# Overlooked *Phytobacter* populations (Enterobacteriaceae) in hospital water systems constitute dynamic reservoirs of antibiotic and metal resistance plasmids

**DOI:** 10.64898/2026.12.30.776127

**Authors:** Natalia Guerra-Pinto, Marta Cobo-Simón, Carolina López-López, Silvia Serrano-Calleja, Miguel D. Fernández de Bobadilla, Sonia Aracil-Gisbert, Fernando Baquero, Val F. Lanza, Teresa M. Coque

**Affiliations:** Department of Microbiology, Ramón y Cajal University Hospital and Ramón y Cajal Health Research Institute (IRYCIS), Madrid, Spain; Biomedical Research Center Network of Infectious Diseases (CIBERINFEC), Madrid, Spain; Instituto de Investigaciones Biomédicas Sols-Morreale (UAM-CSIC), Madrid, Spain; Departament of Biochemistry, School of Medicine, Universidad Autónoma de Madrid (UAM), Madrid, Spain; Biomedical Research Center Network of Epidemiology and Public Health (CIBERESP), Madrid, Spain; Translational Genomics and Bioinformatics Unit, Ramón y Cajal Health Research Institute (IRYCIS), Madrid, Spain

**Keywords:** *Phytobacter*, Enterobacteriaceae, hospital water systems, built environment, antimicrobial resistance, metal resistance, resistance plasmids, plasmidome plasticity, bacterial persistence

## Abstract

Hospital water systems are recognised reservoirs of opportunistic pathogens and antimicrobial resistance (AMR), yet the contribution of less-characterised Enterobacteriaceae remains poorly understood. We investigated *Phytobacter* population structure and plasmidome dynamics through five years of sampling (2019–2024) in a 14-room intensive care unit and additional sampling in emergency waiting rooms and the clinical microbiology laboratory, targeting sink surfaces, drains and P-traps. 687 *Phytobacter* isolates were recovered from 184 of 2,586 samples (7.1%). Diverse populations of *P. diazotrophicus* and *P. ursingii* coexisted and persisted despite changes in ward occupancy and clinical use. Three *P. diazotrophicus* pulsotypes persisted for 3–5 years across 3–7 sink systems, whereas *P. ursingii* showed greater temporal variation. Genomic characterisation of 66 representative isolates (33 with hybrid assemblies) revealed contrasting intralineage diversity and identified 132 plasmids, encompassing classical incompatibility groups, multireplicon configurations, and unclassified elements. Both species harboured extensive metal resistomes, including conserved copper–silver loci and diverse mercury and arsenic operons. Metal resistance modules were widespread in plasmids with and without antibiotic resistance genes. Plasmid-borne *bla*_DHA-7_ in *P. diazotrophicus* and *bla*_VIM_ in *P. ursingii* occurred in platforms widely described in other Enterobacteriaceae. Longitudinal analysis revealed persistence of a multidrug- and metal-resistance plasmid scaffold within a dominant lineage despite variation in accessory regions, structurally diverse rep_2283-carrying plasmids across lineages and species, and heterogeneous plasmid repertoires among closely related isolates. These partially decoupled dynamics of bacterial lineages, plasmid platforms and accessory resistance modules highlight how overlooked *Phytobacter* populations may contribute to the long-term maintenance of AMR in hospital water systems.

## INTRODUCTION

Hospital water systems are increasingly recognised as reservoirs of opportunistic bacterial pathogens and antimicrobial resistance (AMR), with important implications for healthcare-associated infections, particularly those involving members of the families Enterobacteriaceae and Pseudomonadaceae ^1–3^. While infection control strategies have traditionally prioritised patient-associated transmission, growing attention to the microbiology of the built environment has highlighted the role of hospital infrastructure in the persistence and dissemination of multidrug-resistant bacteria ^4,5^. Sink plumbing, particularly drains and P-traps in intensive care units (ICUs), provides favourable ecological niches for bacterial colonisation and biofilm formation ^6^. These environments can sustain bacterial populations over extended periods, providing opportunities for horizontal gene transfer (HGT) and the maintenance and diversification of mobile genetic elements (MGEs) ^6–9^.

Research on AMR in hospital plumbing has largely focused on clinically established Enterobacterales, particularly species of *Klebsiella*, *Escherichia*, and *Enterobacter* ^5,10^. Less-characterised Enterobacteriaceae may also establish persistent populations in these environments, yet their contribution to the maintenance and dynamics of resistance plasmids remains poorly understood. Among the more than 40 genera currently recognised within the family Enterobacteriaceae ^11^, *Phytobacter* was originally described as a genus of plant-associated and environmental bacteria ^12^, phylogenetically related to the *Kosakonia* clade ^13^. The genus currently comprises five species with validly published names, *Phytobacter diazotrophicus*, *Phytobacter ursingii*, *Phytobacter massiliensis*, *Phytobacter palmae* and the recently described *Phytobacter cepae* ^12,14–17^. *P. diazotrophicus* has been implicated in nosocomial outbreaks associated with contaminated intravenous fluids, and *P. ursingii* in cases of neonatal sepsis ^18^. The recent description of “Candidatus *Phytobacter brasiliensis*” from bloodstream isolates further illustrates the emerging clinical relevance and expanding taxonomic diversity of this genus ^19^. However, clinical and ecological information on the genus remains scarce, partly reflecting limitations in routine bacterial identification methods, which can misidentify *Phytobacter* as other Enterobacterales ^20,21^. In particular, its occurrence and long-term population dynamics in hospital water systems remain largely unexplored.

The ecological factors potentially shaping the persistence and evolution of resistance plasmids in hospital plumbing extend beyond antibiotic selective pressure. Metals and other chemical stressors, alongside antibiotic residues, may influence the composition of bacterial communities and their associated resistomes ^22^. Metal exposure may select for bacteria harbouring metal resistance genes (MRGs) and promote co-selection of genetically linked antibiotic resistance genes (ARGs) ^23,24^. Metal resistance determinants may therefore contribute to both bacterial persistence and the maintenance of plasmid platforms carrying or capable of accommodating ARGs ^25^. Previous studies have identified genes encoding CTX-M and SHV extended-spectrum β-lactamases and KPC, NDM and IMP carbapenemases in isolates of *Phytobacter* ^19–21,26^. Although recent studies have provided initial insights into plasmid replicon diversity and plasmid-associated resistance in this genus ^20,26,27^, the diversity and genetic architecture of plasmids harboured by environmental populations, their contribution to AMR, and their maintenance and distribution across bacterial lineages over time remain largely unexplored.

Here, we investigated the population structure and spatiotemporal dynamics of *Phytobacter* in hospital sink systems through five years of longitudinal sampling and genomic characterisation. By integrating species identification, clonal typing, and analysis of antibiotic and metal resistomes and plasmidomes, we examined bacterial persistence and variation in plasmid repertoires over time, both within and across clonal lineages and species. Our aim was to assess the contribution of overlooked enterobacterial populations to the maintenance and diversification of resistance gene pools and their associated genetic platforms in hospital water systems.

## RESULTS

### Spatiotemporal distribution of *Phytobacter* in hospital water systems

During the five-year longitudinal study (March 2019-July 2024) conducted in a 14-room ICU at Ramón y Cajal University Hospital, complemented by additional sink sampling in the Emergency Waiting Room (EWR) and the Laboratory of Clinical Microbiology (LCM), 687 *Phytobacter* isolates were recovered from 184 of 2,586 environmental samples (7.1%). Within the ICU, *Phytobacter* was recovered from 174 of 2,528 environmental samples (6.9%), accounting for 656 of the 17,892 bacterial isolates obtained (3.7%). Recovery was almost exclusively associated with wet environments (654/656 isolates, 99.7%), including sink surfaces (n = 26), drains (n = 146) and P-traps (n = 482). Only two isolates were recovered from dry surfaces, both from a ventilator touchscreen.

*Phytobacter* was detected throughout the four sampling periods encompassing changes in ICU occupancy and ward function, including pre-COVID-19 ICU activity (period A), COVID-19 patient care (period B), temporary ward closure following patient relocation (period C), and repurposing of the former ICU for non-inpatient care (period D) (**Fig. 1**). A total of 78, 50, 94 and 434 isolates were recovered from 57, 22, 13 and 82 positive samples in periods A–D, respectively. Outside the ICU, *Phytobacter* was also recovered from sinks in the EWR (22/723 isolates, 6/36 samples) and the LCM (9/508 isolates, 4/22 samples).

**Fig. 1.**
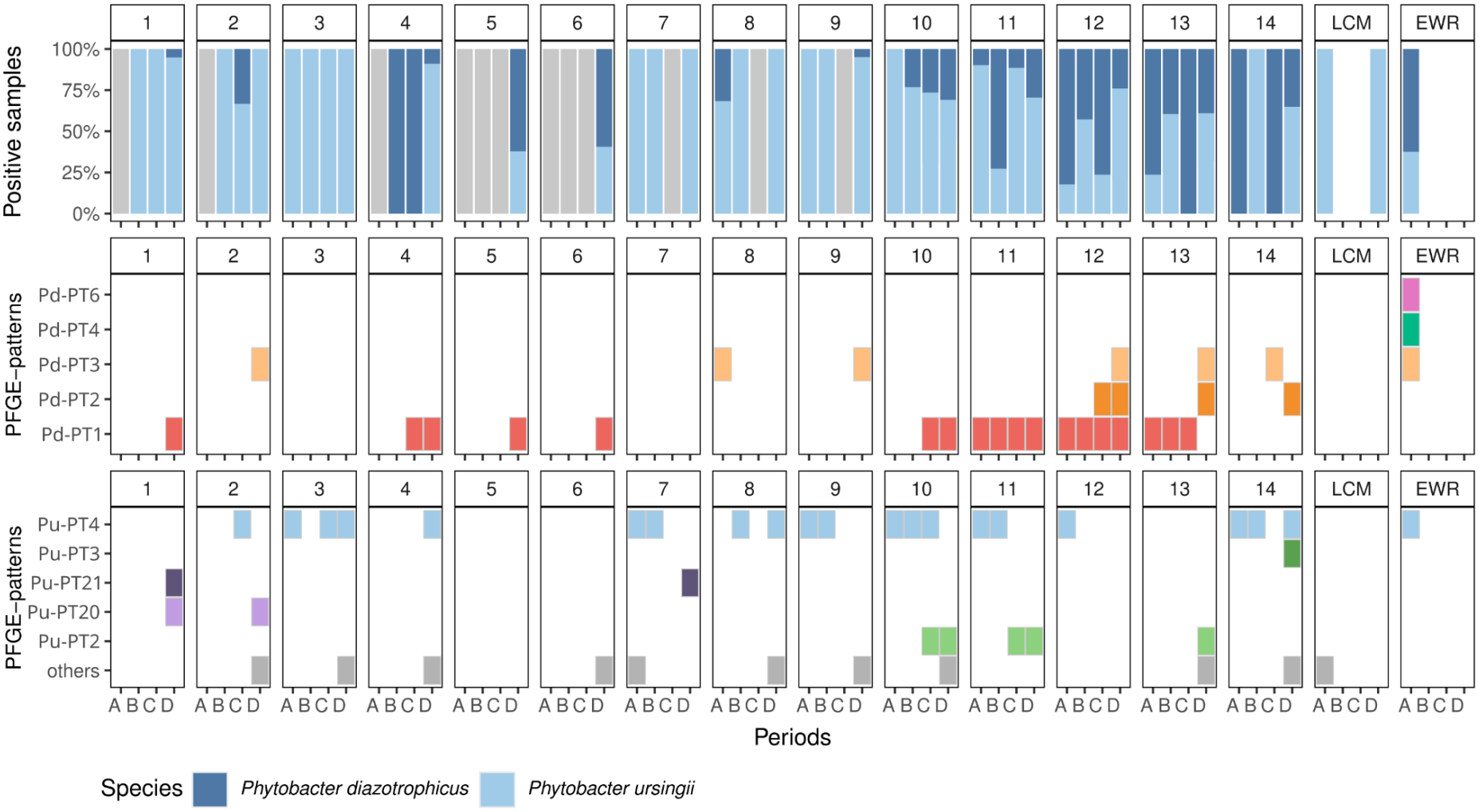
Spatiotemporal distribution of *Phytobacter* species and pulsotypes in hospital water systems. The upper panel shows the relative proportions of samples positive for *P. diazotrophicus* (dark blue) and *P. ursingii* (light blue), initially identified by MALDI-TOF MS across 14 sink systems in the ICU of Ramón y Cajal University Hospital and additional sinks in the Laboratory of Clinical Microbiology (LCM) and Emergency Waiting Room (EWR). Grey bars represent sink systems and sampling periods in which no *Phytobacter* was detected. Numbers 1-14 identify individual ICU sinks. The x-axis represents four sampling periods corresponding to changes in ward occupancy and function: (A) pre-COVID-19 ICU activity (March 2019–February 2020); (B) COVID-19 patient care (July 2020–February 2021); (C) temporary ward closure following patient relocation (July–December 2021); and (D) repurposing of the former ICU for non-inpatient care (February 2022–July 2024). The two lower panels show the spatial and temporal distribution of pulsed-field gel electrophoresis (PFGE) types (PTs) of *P. diazotrophicus* (middle panel) and *P. ursingii* (bottom panel), with individual PTs indicated on the y-axis. Coloured squares indicate the detection of each PT in the corresponding sink system and sampling period. The category “others” comprises the remaining *P. ursingii* pulsotypes. LCM and EWR were each sampled during a single period and are shown separately from the longitudinal ICU sampling.

*P. diazotrophicus* and *P. ursingii* were initially identified by MALDI-TOF MS. During period A, *P. diazotrophicus* was detected in five ICU rooms and *P. ursingii* in eight, with limited spatial overlap. From period B onwards, *P. ursingii* was additionally recovered from rooms 1 and 2, while both species continued to be detected in previously colonised sinks. By period D, both species were detected in ten rooms, whereas only *P. ursingii* was recovered from the remaining four (**Fig. 1**).

To investigate clonal diversity and persistence of bacterial populations, 294 representative isolates were selected for pulsed-field gel electrophoresis (PFGE) according to sampling period, location and antimicrobial susceptibility profile. Isolates from the same sampling site with identical colony morphology and antibiogram were excluded to minimise redundancy. PFGE identified five pulsotypes (PTs) among *P. diazotrophicus* isolates and 17 among *P. ursingii* isolates. Among *P. diazotrophicus* isolates, Pd-PT1 was the predominant pulsotype, detected in eight ICU rooms over the five-year study period. Repeated recovery occurred in rooms 10 (periods C–D), 11 (A–D), 12 (A-D), and 13 (A–C), whereas detection elsewhere was sporadic (**Fig. 1**). Pd-PT2 was first detected during the second half of period C in room 12 and was recovered again during period D, when it was also detected in rooms 13 and 14. Pd-PT3 showed a more sporadic distribution across ICU sinks (6 rooms) and was also recovered from an EWR sink. Co-occurrence of distinct *P. diazotrophicus* pulsotypes was uncommon, with different combinations of Pd-PT1, Pd-PT2 and Pd-PT3 detected only in rooms 12 (second half of period C and period D) and room 13 (period D). Among *P. ursingii* isolates, Pu-PT4 was the predominant pulsotype, detected in 10 of 14 rooms and in an EWR sink, with repeated recovery in rooms 3, 7, 8, 9, 10 and 14. It was also the only pulsotype exhibiting within-type PFGE diversity, comprising several closely related subtypes. Other repeatedly detected pulsotypes included Pu-PT1 (rooms 10 and 11; periods C–D), Pu-PT2 (rooms 10, 11, and 13; periods C–D), Pu-PT5 (room 3; period D), Pu-PT12 (room 8; period D) and Pu-PT13 (room 9; period D), whereas the remaining pulsotypes were detected sporadically. Outside the ICU, Pu-PT18 was recovered from a sink in the LCM mycology laboratory.

### Genomic diversity and species boundaries within *Phytobacter*

To further resolve the genomic diversity and relationships among hospital-associated *Phytobacter* populations, 66 representative isolates, initially identified as *P. diazotrophicus* (n = 39) or *P. ursingii* (n = 27), were selected for Illumina whole-genome sequencing according to spatiotemporal distribution, pulsotype, and antimicrobial susceptibility profile. Of these, 33 isolates were additionally sequenced using Oxford Nanopore technology to improve the resolution of plasmid sequences and resistance-associated regions. These genomes were analysed alongside 35 publicly available *Phytobacter* genomes retrieved from NCBI from clinical, animal, environmental, and food-associated sources, including 18 annotated as *P. diazotrophicus*, three as *P. ursingii*, three as *P. massiliensis*, two as *P. palmae* and nine as unclassified *Phytobacter* spp. (NCBI database accessed October 2025). The resulting dataset of 101 genomes was used to investigate species boundaries, population structure and genomic diversity (**Supplementary Table 1**).

### Phylogenomic structure and taxonomic assignment

The 101 genomes analysed ranged from 5.1 to 5.8 Mb in size, with G+C contents of 51–53%. Core genome phylogeny resolved three major clades, with clade 3 further subdivided into three well-supported subclades (**Fig. 2**). Genome-based classification using BARBET (Bacteria and Archaea Reference-based Bioinformatic Taxonomy) ^28^, following Genome Taxonomy Database (GTDB) nomenclature ^29^, assigned genomes to four recognised species within the genus (*P. diazotrophicus, P. ursingii, P. massiliensis* and *P. palmae*). The phylogenomic groupings broadly corresponded to *P. massiliensis* (clade 1), initially unclassified *Phytobacter* spp. (clade 2), and a third major clade comprising *P. palmae* (subclade 3.1), *P. ursingii* (subclade 3.2), and *P. diazotrophicus* (subclade 3.3) (**Fig. 2**).

**Fig. 2.**
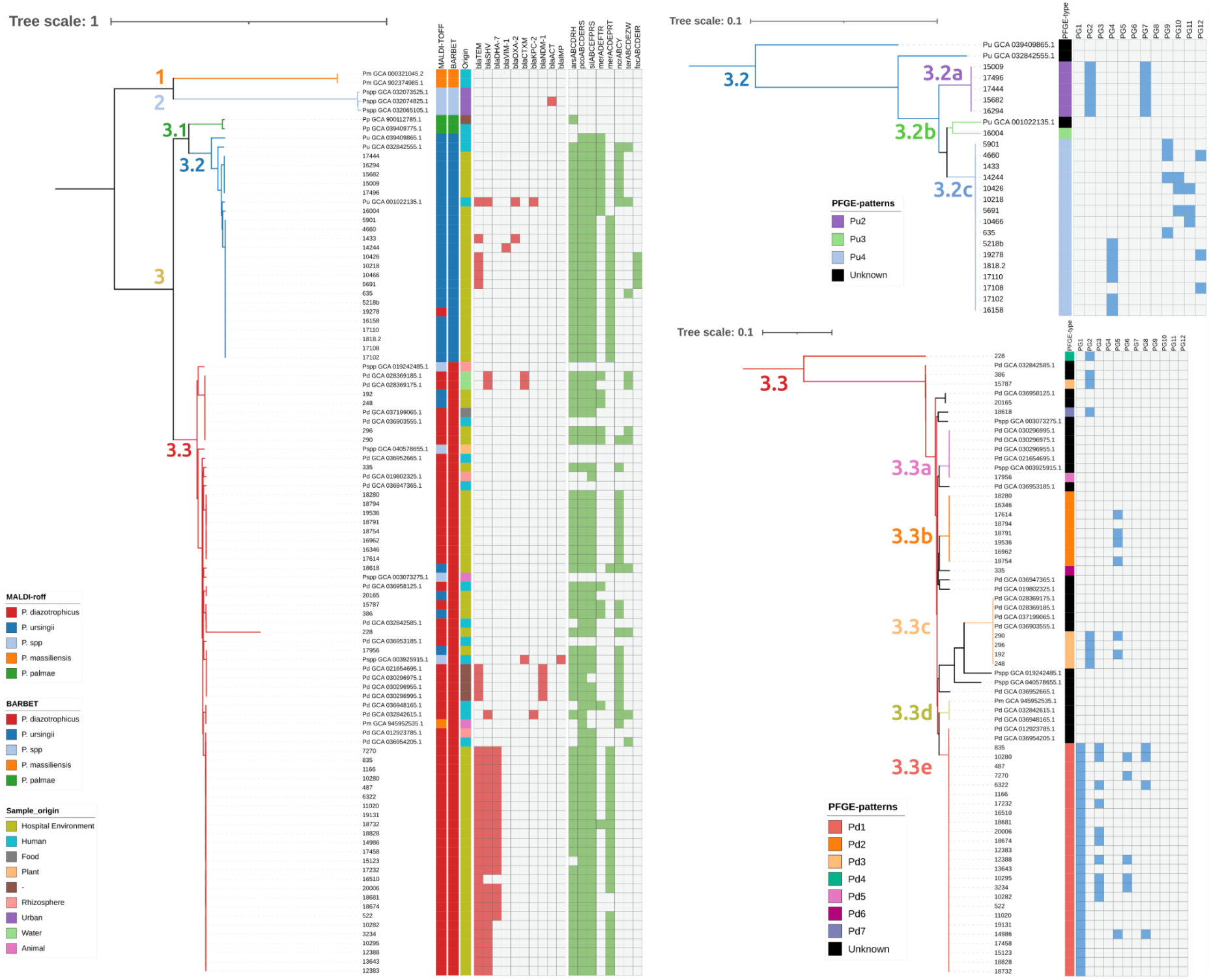
Phylogenomic structure and distribution of resistance determinants among 101 *Phytobacter* genomes. Core-genome phylogeny of 66 hospital environmental isolates from Ramón y Cajal University Hospital and 35 publicly available genomes retrieved from NCBI. The main tree shows the three major phylogenetic clades, including the subdivision of clade 3 into subclades 3.1 (*P. palmae*), 3.2 (*P. ursingii*) and 3.3 (*P. diazotrophicus*). Metadata columns indicate, from left to right, the initial species identification (MALDI-TOF MS for hospital isolates and NCBI annotation for public genomes), genome-based taxonomic assignment using BARBET, isolation source, and the presence of acquired β-lactamase genes (red) and MRGs (green). The right panels show expanded phylogenies of *P. ursingii* (subclade 3.2) and *P. diazotrophicus* (subclade 3.3), with branches coloured according to phylogenetic groups and accompanying heatmaps showing the distribution of plasmid groups (PGs). Blue cells indicate the presence of plasmids belonging to the corresponding PG (only the most represented PGs, 1-12). Scale bars indicate substitutions per site.

Pairwise ANI values supported the major phylogenomic groupings **(Supplementary Fig. 1**). Within the four initially recognised species, ANI ranged from 95.18 to 99.9%. Clade 1 comprised publicly available genomes, including two closely related genomes assigned to *P. massiliensis* (∼99.99% ANI). Clade 2 included three publicly available genomes, from the USA, with pairwise ANI values >98.26%, all of which remained taxonomically unclassified by BARBET. After completion of the genomic analysis, additional ANI comparisons were performed including the newly described *P. cepae* and ‘Candidatus *Phytobacter brasiliensis*’, neither of which was available at the time of the original analysis. ANI values of approximately 98.6% with *P. cepae* supported the assignment of the previously unclassified genomes to this species ^16^. In contrast, the recently described “*Candidatus Phytobacter brasiliensis*” showed an ANI of <90% with all the genomes analyzed ^19^. Within clade 3, *P. palmae*, *P. ursingii* and *P. diazotrophicus,* formed distinct species-level groupings, with interspecies ANI values ranging from 89.47 to 92.46%. ANI values between the three major clades were between 81.23-83.35%, and SNP-based relationships were congruent with the ANI-based groupings.

Comparison of genome-based assignments with the initial identifications obtained by MALDI-TOF MS or retrieved from NCBI revealed several taxonomic discrepancies. BARBET confirmed the assignments of all 57 genomes initially identified as *P. diazotrophicus* and both *P. palmae* genomes, but reassigned five initially identified as *P. ursingii*, one as *P. massiliensis,* and four unclassified genomes to *P. diazotrophicus*. Species assignments changed for 5 of the 66 (7.6%) hospital isolates initially identified by MALDI-TOF MS and 5 of the 35 (14.3%) publicly available genomes annotated in NCBI. Following taxonomic reassessment, the dataset comprised 67 *P. diazotrophicus*, 25 *P. ursingii*, two *P. massiliensis*, two *P. palmae,* four *P. cepae* and one *P. spp* (**Supplementary Table 1**).

### Gene-flow-based species delimitation and population structure

Species boundaries and population subdivision were further investigated using complementary gene-flow-based approaches implemented in ConSpeciFix and PopCOGenT. Only subclade 3.3 (*P. diazotrophicus*) contained sufficient genomes to serve as a ConSpeciFix reference lineage. Although ConSpeciFix generally requires at least 15 genomes in the reference lineage, 26 genomes were required in our dataset owing to the low genomic diversity within this lineage. The high homoplasy-to-mutation ratio (h/m) within the reference lineage (h/m=0.652) was consistent with frequent homologous recombination among its members. The individual addition of a representative genome from each of the other five taxonomic groups reduced the h/m ratio to 0.326 for both *P. ursingii* and *P. palmae*, and 0.157–0.164 for *P. massiliensis, P. cepae,* and the remaining candidate species-level lineage, supporting restricted homologous gene flow between *P. diazotrophicus* and the other major phylogenomic lineages (**Supplementary Fig. 2**). One genome initially assigned to *P. massiliensis* and four initially unclassified genomes showed recombination patterns consistent with their assignment to *P. diazotrophicus* **(Supplementary Table 2).**

PopCOGenT identified 17 gene flow-defined populations across the 101 genomes, revealing substantial population subdivision within recognised species, particularly *P. diazotrophicus*. Whereas *P. massiliensis* and *P. palmae* each formed one population, *P. ursingii* and *P. diazotrophicus* comprised three and ten populations, respectively. The largest *P. diazotrophicus* population (44 genomes) was further subdivided into three subpopulations whereas 23 of the 25 *P. ursingii* genomes belonged to a single population. The four *P. cepae* genomes clustered into one population, whereas the remaining unclassified *Phytobacter* genome formed an independent lineage, consistent with their genomic divergence from the other four recognised species. The genome initially identified as *P. massiliensis* (GCA_945952535.1) showed evidence of recent gene exchange with two *P. diazotrophicus* genomes, further supporting its reassignment. Together, both approaches broadly supported the species-level groupings inferred from core-genome phylogeny and ANI while revealing finer-scale population structure.

### Persistence and genomic diversity of hospital-associated *Phytobacter* lineages

SNP-based comparisons revealed distinct patterns of persistence and genomic diversity among hospital-associated *P. ursingii* and *P. diazotrophicus* lineages (**Supplementary Fig. 3**).

Within *P. diazotrophicus* (subclade 3.3), five phylogenetic groups (3.3a–3.3e) were identified. Group 3.3a comprised five publicly available genomes from Japan (2015–2020, 0-75 SNPs) and one ICU sink isolate (Pd-PT5), differing from them by 244–281 SNPs. Group 3.3b (Pd-PT2) included eight ICU sink isolates from three rooms (12, 13 and 14; December 2021–May 2023; 0–100 SNPs). Group 3.3c comprised four isolates from the EWR (March–May 2022; 4–358 SNPs) and five public genomes from rhizosphere, human, food and fomite sources in Italy, Brazil and Singapore (2015–2023). Two Singaporean genomes differed by a single SNP, whereas the remaining pairwise distances among public genomes ranged from 237 to 55,271 SNPs. Group 3.3d comprised three public genomes from human and zebrafish sources (2018–2021; 275–436 SNPs) with no detectable plasmids.

Group 3.3e encompassed the predominant hospital-associated lineage Pd-PT1, including its PFGE variant Pd-PT1a, with 25 ICU sink isolates from seven rooms (1, 4, 6, 10, 11, 12 and 13; March 2019–December 2023; 0–324 SNPs) (**Supplementary Fig. 4B**). Hierarchical clustering identified two groups, Pd-G1 (10 isolates, 0–46 SNPs) and Pd-G2 (14 isolates, 0–53 SNPs), separated by 94–146 SNPs, and one more distantly related isolate (184–324 SNPs). These groups remained stable at thresholds of 53 and 75 SNPs but were subdivided at 40 SNPs (see Materials and Methods). Pd-G1 and Pd-G2 persisted between 2019 and 2023 across six and five rooms, respectively, with spatial overlap in four (6, 11, 12 and 13). Pairwise SNP distances ranged from 0 to 278 within sinks and from 2 to 324 between sinks. Isolates from different rooms (11 and 12) sampled approximately 18 months or nearly four years apart differed by as few as 2 and 10 SNPs, respectively, whereas those recovered from the same sink component on the same date differed by 94–274 SNPs. Two public genomes from human and rhizosphere sources differed from hospital isolates within this group by 271–615 SNPs.

Within *P. ursingii* (subclade 3.2), three phylogenetic groups were identified. Pu-PT2 (3.2a) comprised five isolates from two ICU rooms (10 and 11; September 2021–April 2022; 1–96 SNPs). Pu-PT3 (3.2b) comprised a single ICU isolate differing by 22,834 SNPs from a public genome of human origin from the USA. Group 3.2c included 16 isolates initially assigned to Pu-PT4 and its PFGE variants from eight ICU rooms (3, 4, 7, 8, 9, 10, 11 and 14; March 2019–May 2023), exhibiting considerable genomic heterogeneity (3–644 SNPs) (**Supplementary Fig. 4A**). Hierarchical clustering identified four groups (Pu-G1 to Pu-G4) that remained stable across thresholds of 40–75 SNPs. Pu-G1 comprised five isolates (3–39 SNPs) representing four PFGE profiles from three rooms (3, 4 and 14; 2019–2023). Pu-G2 (6 SNPs) and Pu-G3 (18 SNPs) each comprised two isolates recovered approximately three and twelve months apart in rooms 11 and 10, respectively, whereas Pu-G4 (40 SNPs) comprised two isolates from different rooms (7 and 8) sampled two weeks apart. The remaining five isolates were more distantly related. Genomic groupings did not consistently correspond to PFGE subtypes, with distances of 632 SNPs between isolates sharing Pu-PT4i and as few as 6 SNPs between isolates with different PFGE subtypes. The proportions of core genes (0.78 and 0.76) and of the highly conserved fraction of the accessory genome (0.73 and 0.65) did not differ significantly between *P. diazotrophicus* and *P. ursingii*, respectively (**Supplementary Fig. 5**).

### Antibiotic and metal resistomes

We analysed acquired antibiotic resistance genes (aARGs) and metal resistance genes (MRGs), their genetic contexts and distribution across species and clonal lineages. These repertoires were also compared with those identified in publicly available genomes (**Fig. 2; Supplementary Tables 2 and 3**).

#### The antibiotic resistome

aARGs were predominantly detected in *P. diazotrophicus,* whereas most *P. ursingii* isolates lacked them. The identified genes encoded β-lactamases of classes A (*bla*_TEM-1_, *bla*_SHV-12_), B (*bla*_VIM-1_), C (*bla*_DHA-7_) and D (*bla*_OXA-2_), together with genes associated with resistance to aminoglycosides, chloramphenicol, quinolones, trimethoprim, sulfonamides, rifampicin, macrolides and triamilides, and colistin **(Supplementary Table 3)**. Most aARGs were associated with recognisable MGEs, including class 1 integrons, transposons, and composite multiresistance regions (MRRs).

The carbapenemase gene *bla*_VIM-1_ was embedded in a class 1 integron with the gene array *int*I1*-bla*_VIM-1_*-aac(6′)Ib-dfrB1-aadA1-catB2-qacEΔ1/sul1* with an insertion containing the *msr(E)- mph(E*) module in a Pu-PT4 isolate. This integron has previously been identified in multiple Enterobacterales species circulating in our hospital over several years ^30^. The cephalosporinase gene *bla*_DHA-7,_ identified in Pd-PT1 isolates, was located within a composite MRR comprising several resistance modules. These included a *bla*_DHA-7_ containing region associated with *qnrB4* and *psp* genes ^31^, and a complex class 1 integron with the gene array *aac(6′)-IIc*–D*ereA*-IS*1247*–*aac(3)-IIg*–*arr7-ereA2-qacE-sul1*, previously reported in multidrug-resistant *Enterobacter cloacae* complex plasmids ^32,33^. Both resistance modules were embedded within a larger mercury transposon (**Supplementary Figs 6 and 7**). The *bla*_SHV-12_ and *bla*_TEM-1_ genes were also identified in these composite regions while *bla*_OXA-2_ was located within a class 1 integron. Other aminoglycoside resistance genes were associated with well-characterised transposons Tn*5393* (*aph(3″)-Ib and aph(6)-Id,* also known as *strB*-*strA,* respectively) and Tn*903* (*aph(3′)-Ia*) or occurred as integron-associated gene cassettes. The multidrug efflux pump genes *oqxAB* were detected in 50 of the 66 hospital-associated genomes (75.8%).

Publicly available genomes revealed additional resistome diversity. No aARGs were detected in *P. palmae*, *P. massiliensis, P. cepae*, or unclassified *Phytobacter* genomes, and only one of the three public *P. ursingii* genomes carried them. In contrast, publicly available *P. diazotrophicus* genomes exhibited a broader resistome, including additional genes associated with resistance to β-lactams (*bla*_CTX-M_, *bla*_KPC_, *bla*_IMP_ and *bla_NDM_*), aminoglycosides (*armA*), macrolides [*msr(E)* and *mph(E)*], rifampicin (*arr-3*), fosfomycin (*fosA3*), colistin (*mcr-9.2*), trimethoprim (*dfrA1*), and chloramphenicol (*catA*, *catB*) (**Fig. 2**).

#### The metal resistome

Hospital sink isolates exhibited a diverse repertoire of metal resistance and homeostasis determinants, including genes associated with mercury (*mer* operons), copper (*pcoABCDRSE*), copper and silver (*silPABFCRSE*), arsenic (*ars*), chromium (*chrAB*), iron (*fecIRABCDE*), tellurium (*ter*) and nickel (*ncrABCY, nirABCD*). All *P. diazotrophicus* and *P. ursingii* sink isolates carried the *pco* and *sil* operons, either alone or in combination with additional MRGs. Whereas *mer* and *ars* genes were associated with diverse operon architectures, the *pco*, *sil*, *fec,* and *ncr* loci showed highly conserved genetic organisation.

Mercury resistance determinants displayed structural diversity. A total of 74 *mer* operons were identified in 55 isolates, including 13 carrying multiple copies. Two major operon architectures were recognised, *merRTPCADE* and *merRPTFADE*. The former predominated (53/74 operons; 71.6%) and included variants resembling the *mer* operons of Tn*21* (4 operons in 4 isolates), Tn*1696* (48 operons in 41 isolates) and Tn*501* (1 operon), based on gene organisation and amino acid sequence similarity to characterised mercury resistance systems. The remaining 21 operons (in 15 isolates) were Tn*5053-*like. All but one operon were plasmid-borne, with only one *merRPTFADE* operon being chromosomally located. Although these operons resembled *mer* regions of reference mercury resistance transposons, the corresponding transposons were generally absent.

Multiple *mer* operons occurred in diverse genomic configurations. Four isolates carried Tn*21*-like and Tn*1696*-like operons on the same plasmid, while five harboured two Tn*1696*-like operons on a single plasmid, two of which also carried an additional copy on another plasmid. Other configurations included Tn*1696*-like and Tn*5053*-like operons on separate plasmids, three Tn*5053*-like copies distributed between two plasmids, and Tn*501*-like and Tn*1696*-like operons on different plasmids. Notably, one isolate carried five Tn*5053*-like operons distributed across the chromosome (one copy) and two plasmids (two copies each).

The *pcoABCDRSE* and *sil*PABFCRSE operons were chromosomally located in 35 of 66 isolates (53%), forming the copper homeostasis and silver resistance island (CHASRI) in 34 of them ^34^. Plasmid-borne copies were detected both in isolates lacking chromosomal copies and in some carrying them. Multiple plasmid-associated copies of both operons were identified in three isolates. In one isolate, two copies of each operon were present on each of two plasmids, whereas in two other isolates, two copies of each operon occurred on the same plasmid.

Arsenic resistance genes were detected in all isolates and were predominantly chromosomal. The predominant operon was *arsRDABC*, with an additional *arsH* gene present in 63.6% of isolates. Nickel and chromium resistance determinants showed a more heterogeneous distribution. Among the 38 isolates carrying *ncr* genes, 19 harboured *ncrABCY* together with *chrAB*, whereas the remaining 19 carried *ncrAC* alone. The *ncr* genes were chromosomal in 27 isolates and plasmid-borne in 11, while *chrAB* was plasmid-associated in 11 of the 19 isolates carrying these genes (58%). Chromosomal *nirB* was identified in 19 isolates (28.8%), and *fec* genes occurred exclusively on plasmids in four isolates.

Nearly all hospital-associated genomes also carried chromosomal determinants involved in copper (*cutE*, *copA*, *corACD*), nickel (*nikABCR*) and molybdenum (*mobABC*) homeostasis, consistent with a conserved repertoire of iMRGs ^25^.

### The plasmidome

Plasmid diversity was characterised using complementary approaches based on replicon typing with MOB-typer, plasmid taxonomic unit (PTU) assignment using COPLA ^35^, and clustering according to gene-content similarity using PATO ^36^. A total of 132 plasmids were identified in 63 of the 66 sequenced hospital environmental isolates, comprising 49 plasmids from 22 *P. ursingii* genomes (36 from Pu-PT4, 12 from Pu-PT2 and 1 from Pu-PT3) and 83 from 41 *P. diazotrophicus* genomes (57 from Pd-PT1, 7 from Pd-PT2, 10 from Pd-PT3, 1 from Pd-PT4, 2 from Pd-PT5 and 6 from other lineages) **(Supplementary Table 5)**. Individual plasmids recovered from different isolates of the same clonal lineage were retained to capture variation in plasmid repertoires and genetic composition.

IncF-associated replicons were prominent, frequently occurring in multireplicon configurations, alongside replicons of classical incompatibility groups C, X5, X2, P, HIA, HIB and L/M, and small plasmids (rep_2335 and rep_1987). Of the 132 plasmids, 80 (60.6%) could not be assigned to a PTU using COPLA, and 40 (30.3%) lacked identifiable replicons using MOB-typer. The proportion of plasmids lacking PTU assignments was similar among single-contig (54/89, 60.7%) and multi-contig (26/43, 60.5%) plasmid sequences.

To investigate genetic relationships independently of reference-based classifications, plasmids were clustered into 17 plasmid groups (PGs) and 31 singletons according to gene-content similarity (**Fig. 3**). Of the 36 plasmids lacking both identifiable replicons and PTU assignments, 23 formed eight distinct PGs. This approach revealed groups comprising plasmids with variable sizes, resistance gene repertoires and replicon compositions (**Fig. 4**).

**Fig. 3.**
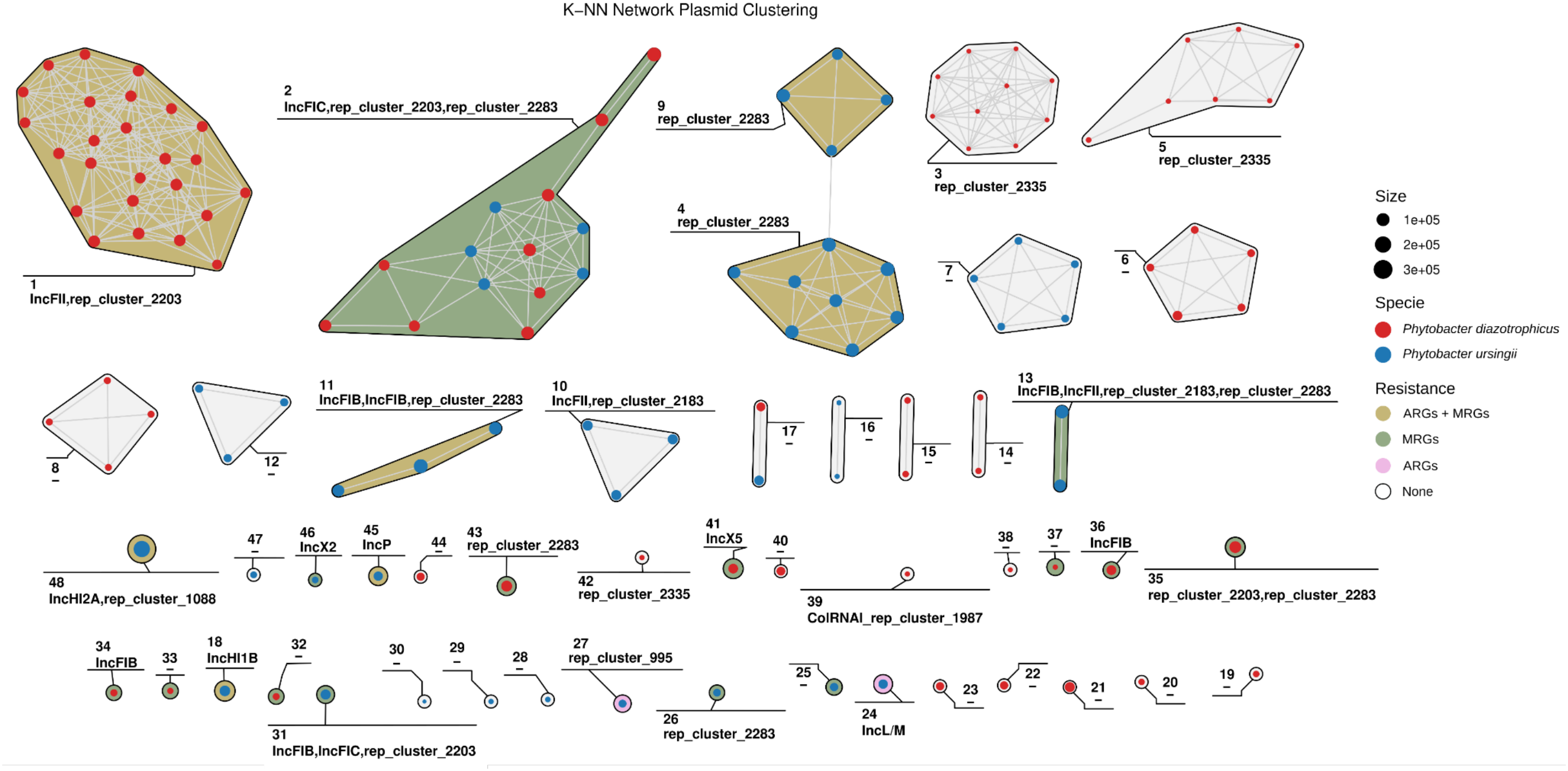
Diversity and gene-content relationships of plasmids recovered from hospital-associated *Phytobacter* isolates. Plasmid similarity network constructed using the k-nearest-neighbour (k-NN) algorithm (k=10) based on gene-content similarity determined using the Pangenome Analysis Toolkit (PATO). Each node represents an individual plasmid, with node size proportional to plasmid length and node colour indicating the host species (*P. diazotrophicus*, red; *P. ursingii*, blue). Coloured outlines indicate the presence of antibiotic resistance genes (ARGs), metal resistance genes (MRGs), both categories or neither. Edges connect plasmids with a gene-content Jaccard similarity >0.5 and a relative difference in plasmid size below 50%. Plasmid groups (PGs) were identified by Louvain community detection and assigned arbitrary numerical identifiers. Replicon types determined using MOB-typer are indicated alongside the corresponding PG labels.

**Fig. 4.**
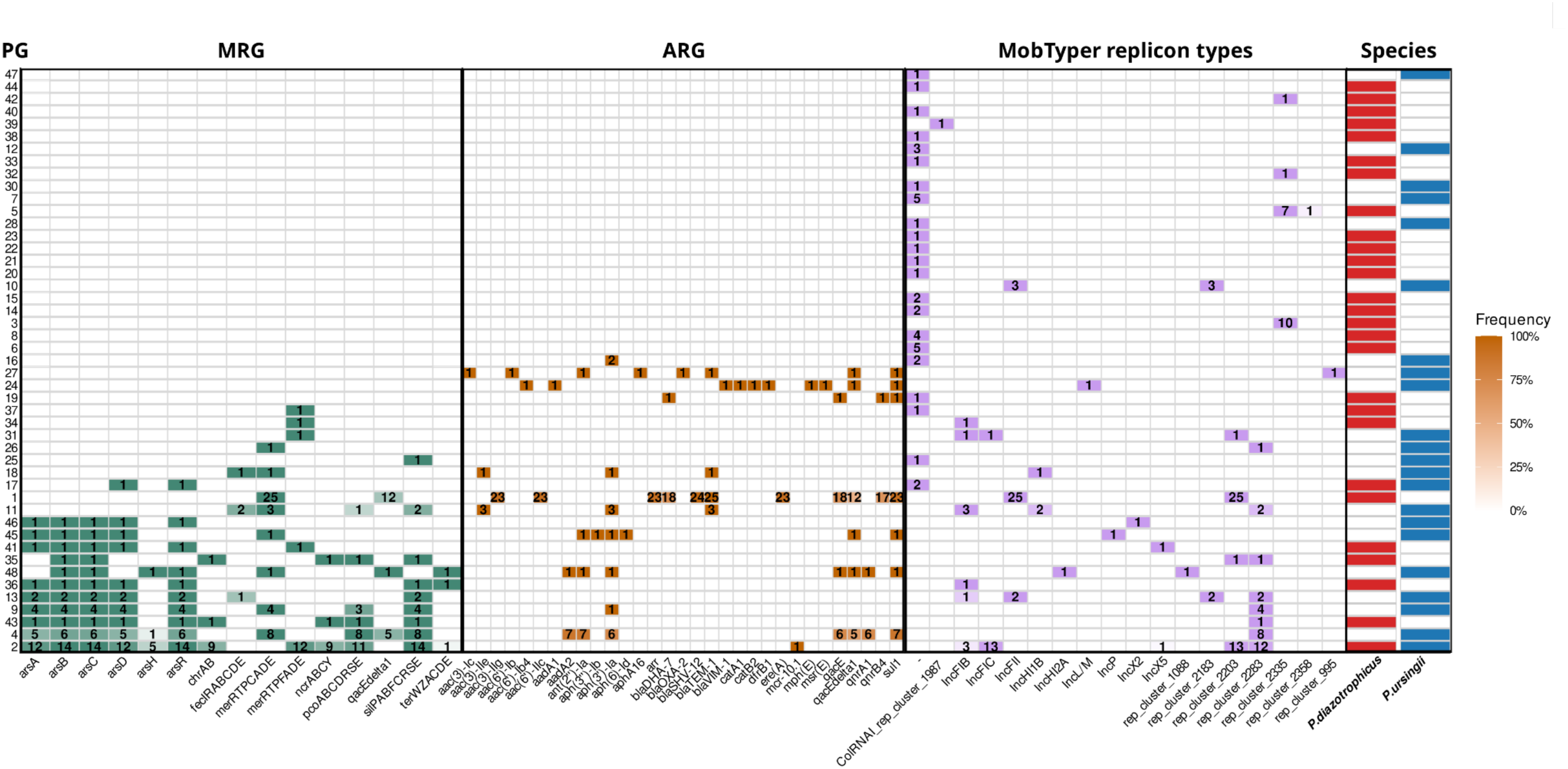
Distribution of resistance determinants and replicon types across plasmid groups in hospital-associated *Phytobacter*. Heatmap showing the distribution of metal resistance genes (MRGs), antibiotic resistance genes (ARGs) and plasmid replicon types identified using MOB-typer across plasmid groups (PGs). Each row represents a PG. Numbers within cells indicate the number of plasmids within each PG carrying each determinant or replicon type. Colour intensity represents the relative frequency of each feature within the PG. The bacterial host species are indicated on the right (*P. diazotrophicus*, red; *P. ursingii*, blue).

A prominent feature of the hospital-associated plasmidome was the occurrence of 31 medium-to-large plasmids carrying the rep_2283 replicon. These plasmids frequently carried *pco–sil* regions together with variable combinations of *ars*, *mer*, *nir* and *chr* determinants, occasionally accompanied by aARGs. They were distributed among eight PGs (PG2, PG4, PG9, PG11, PG13, PG26, PG35, PG43), with rep_2283 occurring either alone or in combination with IncF-associated replicons. Related replicons have also been identified in publicly available *Phytobacter* plasmids carrying ESBL or carbapenemase genes, although rep_2283 remains poorly represented in plasmid reference databases ^37^. PTU assignments among plasmids within these eight PGs were restricted to PG2 and PG4, with 12 of 14 and two of eight plasmids, respectively, assigned to cPTU-24864. In contrast, plasmids carrying *mer* operons as their only identified metal resistance determinants occurred across diverse replicon backgrounds, including multireplicon IncF, IncP, IncX5 and IncHI-associated plasmids (**Figs. 3 and 4, Supplementary Table 5**).

Predicted mobility also varied across the hospital-associated plasmidome. Of the 132 plasmids, 20 were predicted to be conjugative, 48 mobilisable and 64 non-mobilisable (**Supplementary Table 5)**. Whereas some PGs exhibited consistent predicted mobility profiles, others, including PG2 and PG4, comprised plasmids predicted to be either conjugative or non-mobilisable. Small plasmids lacking identified ARGs and MRGs were also represented, particularly among mobilisable and non-mobilisable elements.

### Spatiotemporal dynamics and plasticity of plasmid repertoires

Longitudinal sampling enabled the analysis of plasmid repertoires within and across *Phytobacter* populations inhabiting hospital sink systems (**Fig. 5**). Repeated recovery of plasmids belonging to the same PG was accompanied by variation in their scaffold architecture and accessory gene content as well as in the additional plasmids carried by individual isolates.

**Fig. 5.**
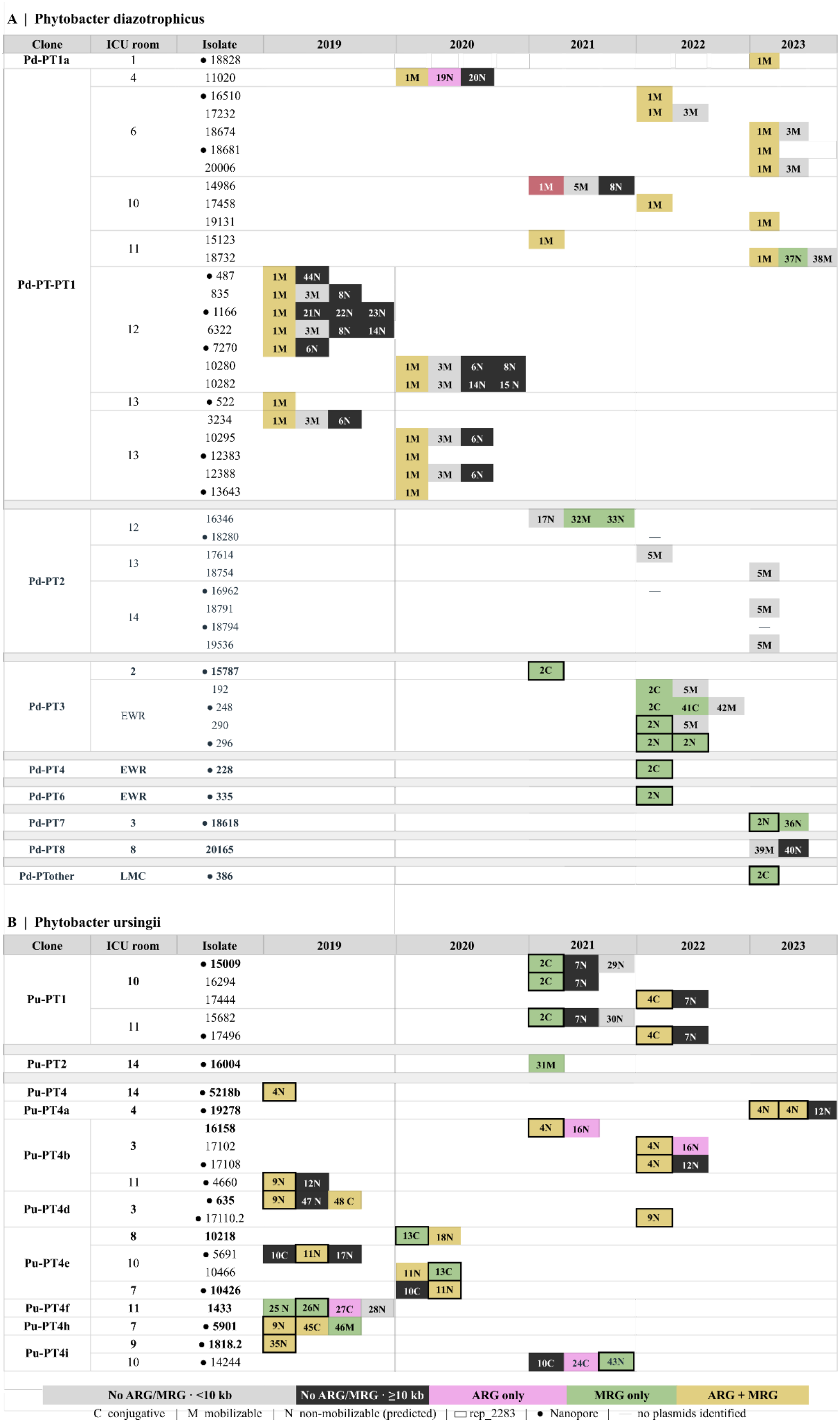
Spatiotemporal dynamics and plasticity of plasmid repertoires in hospital-associated *Phytobacter* populations. Plasmid repertoires of individual *P. diazotrophicus* (A) and *P. ursingii* (B) isolates recovered from hospital sink systems between 2019 and 2023, organised by clonal lineage, sampling room and year of isolation. Each row represents an individual isolate, and each rectangle represents an individual plasmid labelled according to its plasmid group (PG) and predicted mobility (C, conjugative; M, mobilisable; N, non-mobilisable). Colours indicate the presence of antibiotic resistance genes (ARGs), metal resistance genes (MRGs), both categories or neither, with plasmids lacking ARGs and MRGs further differentiated by size (<10 kb or ≥10 kb). Black outlines indicate plasmids carrying the rep_2283 replicon. Dashes indicate isolates with no detectable plasmids.

PG1 plasmids were consistently recovered from all isolates of the persistent *P. diazotrophicus* Pd-PT1 lineage across multiple ICU sinks between March 2019 and December 2023. These plasmids, predominantly assigned to PTU-E61 and carrying the FII-associated rep_2203 replicon, typically harboured the composite MRR described above, comprising the *bla*_DHA-7_ module and the complex class 1 integron embedded within a larger mercury transposon. PG1 plasmids shared a conserved scaffold but varied in size (89–153 kb) and in the presence, arrangement and orientation of resistance modules, ranging from rearrangements within individual modules to the absence of entire antibiotic resistance regions (**Supplementary Figs. 6 and 7**). Although Pd-PT1 isolates carried a PG1 plasmid, their overall plasmid repertoires varied both across sinks and over time within individual sink systems (**Fig. 5**). Notably, five isolates with no detectable chromosomal SNP differences, recovered from the same sink (room 12) over an 11-month period, exhibited five distinct plasmid repertoires, sharing only PG1. All additional plasmids remained unclassified.

Within *P. ursingii* subclade 3.2c, plasmid repertoires varied both within and across groups of closely related isolates. The five Pu-G1 isolates, recovered from three ICU rooms between 2019 and 2023 (3–39 chromosomal SNPs), consistently harboured rep_2283-containing plasmids of PG4 or PG9 but differed in their plasmid repertoires. All 16 isolates of subclade 3.2c carried rep_2283-containing plasmids, distributed among seven PGs (PG4, PG9, PG11, PG13, PG26, PG35 and PG43).

Whereas rep_2283 was also detected in all five Pu-PT2 isolates (subclade 3.2a), in association with IncFIC and rep_2203, plasmids from subclade 3.2c exhibited more diverse replicon configurations. PG9 plasmids of approximately 118 kb were recovered from two isolates differing by 252 chromosomal SNPs. Accessory resistance regions differed, including class 1 integrons in PG4 and Tn*903*-associated *aph(3′)-Ia* in PG9 (**Supplementary Figs. 9 and 10**).

In contrast to the association of PG1 with Pd-PT1, PG2 plasmids (predominantly assigned to cPTU-24864; 114-244 kb) were detected between 2021 and 2023 across multiple lineages of both species. These plasmids varied in both scaffold architecture (replicon combinations and components of the plasmid transfer machinery) and accessory resistance regions, including the presence and organisation of *mer*, *ncr* and *chr* loci **(Supplementary Fig. 8)**. Predicted mobility also varied among single-contig plasmid assemblies, including conjugative and non-mobilisable configurations. One PG2 variant carried *mcr-10.1*. Other rep_2283-containing plasmids, particularly PG4 and PG9 (**Supplementary Figs. 9 and 10**), were recovered from *P. ursingii* populations before the first detection of PG2 (**Fig. 5)**.

Both repeatedly recovered and sporadically detected *Phytobacter* populations harboured additional plasmids with diverse genetic backgrounds (**Fig. 5, Supplementary Table 4**). These included the *bla*_VIM-1_ -carrying IncL/M plasmid (PG24) in a Pu-PT4 isolate, related to plasmids previously identified in Enterobacterales species circulating in our hospital, including sink-associated isolates ^30^, and PG27 (PTU-Pse23), carrying the uncommon rep_995 replicon, also reported in *Pseudomonas* and other environmental and water-associated bacteria ^38^. Plasmids lacking identified aARGs and aMRGs also contributed to plasmidome diversity, including PG10 (cPTU-33115_1), with its mosaic IncFIIY/rep_2183 replicon configuration, PG7 (partially assigned to PTU-E104), and several unclassified plasmids. Variation in plasmid carriage was also observed within Pd-PT2, with one plasmid-bearing isolate differing by only 3–6 chromosomal SNPs from three isolates lacking detectable plasmids.

## DISCUSSION

Our five-year longitudinal study revealed the sustained presence of genetically diverse populations of *Phytobacter* in hospital water systems, despite substantial changes in the occupancy and clinical use of the sampled ICU. Beyond documenting the persistence of this overlooked genus, we identified considerable plasmidome diversity and plasticity within and across bacterial lineages and species, with plasmids carrying diverse combinations of aARGs and aMRGs. The long-term persistence of plasmid platforms, variation in their genetic architecture and differences in plasmid repertoires among closely related isolates highlight the contribution of environmental bacterial populations to the maintenance and diversification of mobile resistance elements in hospital ecosystems.

*Phytobacter* appears to be an established component of the hospital water-associated microbiota, as evidenced by the long-term coexistence of genetically diverse populations of *P. diazotrophicus* and *P. ursingii* across different rooms and sampling periods, including after patient removal and ICU repurposing, and their detection in other hospital areas. Particularly striking was the extent of diversity at multiple levels of population organisation, encompassing distinct species, lineages and genetically differentiated groups within persistent lineages, even within individual sink systems. The coexistence of distinct species and persistent lineages was previously documented for the *Serratia marcescens* complex inhabiting the same hospital water infrastructure, although with more limited genomic diversity within persistent sink-associated clones ^30^. However, the predominant focus of hospital water studies on major clinical pathogens, particularly multidrug-resistant lineages, and sink-associated transmission has left fine-scale bacterial population structure and temporal dynamics largely unexplored, with even less attention devoted to environmental taxa ^3,5,6,9^. In the case of *Phytobacter*, historical misidentification may have further obscured its distribution and ecological relevance ^20,21^, despite increasing reports of human infections and colonisation, including isolates carrying plasmid-borne ESBL and carbapenemase genes ^16–20,39,40^. Hospital-associated isolates have also been recovered from a water faucet in a neonatal ICU in Singapore ^41^ and hospital effluents in Brazil ^42^.

Accurate taxonomic and population-level resolution is particularly relevant for understanding the ecology and epidemiology of this genus. Gene-flow analyses refined the taxonomic framework inferred from phylogenomics and ANI. ConSpeciFix supported reduced homologous exchange between *P. diazotrophicus* and the other major species-level lineages, whereas PopCOGenT revealed multiple gene-flow populations within recognised species, particularly *P. diazotrophicus*. These complementary results highlight how broad barriers to homologous recombination may coexist with finer-scale populations reflecting more recent gene flow ^43–45^. However, the limited and uneven representation of *P. massiliensis*, *P. palmae* and other species-level lineages constrains comparisons of population subdivision among species. Broader sampling of environmental and clinical populations will help establish whether the PopCOGenT populations correspond to distinct ecological niches ^45^. The distribution of hospital isolates across these populations also provides a framework for investigating the relative contributions of local lineage persistence and recurrent introductions of widespread environmental populations.

The plasmidome of hospital-associated *Phytobacter* populations revealed considerable diversity and genetic connectivity across bacterial taxa. Despite growing evidence of plasmid diversity in environmental Enterobacteriaceae ^27^, and mercury-resistant intestinal Enterobacterales from healthy individuals ^25^, knowledge of the *Phytobacter* plasmidome remains limited to replicon profiling and the characterisation of a few individual plasmids carrying clinically relevant ARGs ^20,42,46^. The plasmidome described here encompassed well-established plasmid families, mosaic multireplicon plasmids, rarely documented platforms, and elements unclassified by current reference-based typing approaches. The genetic differentiation between *P. diazotrophicus* and *P. ursingii* was not fully mirrored by the distribution of their plasmids. Genetic similarities also extended to plasmids from other bacterial genera, as illustrated by the IncL/M plasmid carrying *bla*VIM-1, previously identified in multiple Enterobacterales species inhabiting the same hospital sink systems ^30^, mosaic IncF and IncHI plasmids, including those with the HI2-rep_1088 configuration, and IncP plasmids (PG45). The occurrence of rep_995 (PG27, PTU-Pse23), associated with *Pseudomonas* and other water-associated bacteria, suggests connections with more distant bacterial taxa ^38^. Closely related plasmids not resolved by conventional replicon typing but carrying different carbapenemase genes (*bla*_IMP-1_ and *bla*_GES-5_) have also been identified in clinical isolates of *P. ursingii* and *Serratia marcescens* ^46^. Shared genetic features also encompassed accessory regions, including the MRR associated with *bla*DHA-7 ^31^ and widely disseminated complex class 1 integrons ^32,33^. Notably, plasmid platforms commonly associated with ESBLs or carbapenemases were recovered without these determinants, whereas poorly characterised platforms harboured clinically relevant aARGs. Plasmids carrying rep_2283, a replicon infrequently represented in plasmid databases ^37^, exemplify this diversity. Distributed across eight PGs, they combined conserved metal resistance modules with variable replicon compositions and accessory regions. While PG2 plasmids generally carried MRGs without aARGs, one variant also harboured *mcr-10.1,* a member of a family of colistin resistance genes particularly enriched in clinical *Enterobacter* isolates ^47^. Plasmids carrying this replicon in public genomic collections also harboured ESBL and carbapenemase genes (this study). Although the distribution of ARGs and the evolution of antibiotic resistance islands are shaped by the evolutionary history of bacterial hosts and plasmid lineages ^48,49^, the spectrum of plasmid platforms involved in AMR may be substantially underestimated by studies focusing on a restricted range of bacterial taxa and resistance determinants.

Our analysis revealed partially decoupled dynamics of bacterial lineages, plasmid platforms and accessory resistance modules. Previous longitudinal studies of hospital water systems have documented bacterial and plasmid persistence, as well as multilevel genetic mobility, primarily in the context of clinically relevant ARGs ^6,9,30,50^. Our study extends these observations to the broader plasmid repertoire of persistent environmental bacterial populations. A conserved multidrug- and metal-resistance plasmid scaffold (PG1) persisted within the dominant *P. diazotrophicus* Pd-PT1 lineage, despite considerable variation in its accessory regions, ranging from rearrangements within individual resistance modules to the absence of entire antibiotic resistance regions. In PG2, structural variation extended to the scaffold itself, affecting replicon combinations and components of the transfer machinery, with differences in predicted mobility. The occurrence of PG2 across lineages of both species and the distribution of rep_2283 across different plasmid platforms within *P. ursingii* further illustrate the dynamic associations between plasmid components, plasmid platforms and their bacterial hosts. Variation in overall plasmid repertoires was exemplified by five Pd-PT1 isolates with no detectable core-genome SNP differences recovered from the same sink over 11 months, and by isolates with and without detectable plasmids within Pd-PT2. Chromosomal relatedness may therefore poorly reflect plasmidome similarity, even within bacterial lineages persisting in the same habitat. Much of this diversity would have been overlooked by analysing a single representative of each clonal lineage.

A distinctive feature of hospital-associated *Phytobacter* populations was the extent and genetic diversity of their metal resistomes. Multimetal resistance systems are also abundant in non-*Escherichia* Enterobacteriaceae from the human gut ^25^. However, comparative studies of the genetic organisation of metal resistomes in environmental Enterobacteriaceae beyond the major clinical pathogens remain scarce. Copper and silver resistance systems (*pco* and *sil*), widely distributed among Enterobacteriaceae ^34^, were ubiquitous among hospital-associated isolates of both *Phytobacter* species. These systems occurred on chromosomes and plasmids, sometimes in multiple copies. The structural conservation of *pco–sil* regions, *ncr* and *fec* loci across different genetic backgrounds contrasted with the extensive diversity of *mer* operon configurations. **A**lthough the evolution and dissemination of *mer* operons have historically been studied in the context of mercury resistance transposons ^51^, recent genomic studies have revealed considerable variation in their organisation and distribution across plasmid platforms ^25,52^. The coexistence of *mer* operons related to those of Tn*21*, Tn*1696,* Tn*5053* and Tn*501* reflects genetic connections with mercury resistance gene pools spanning phylogenetically distant bacterial taxa ^53^. These *mer* operons occurred on diverse plasmid platforms, sometimes in multiple copies within individual plasmids and genomes, often without the corresponding intact transposon structures.

The modular organisation and distribution of metal resistance determinants across plasmid platforms highlight their importance as major building blocks of the accessory genome of these environmental enterobacterial populations. The occurrence of metals and other chemical stressors in hospital sink systems ^22^ provides an ecological context for their potential selection. Such selection could contribute not only to conventional co-selection but also to the maintenance of plasmid platforms capable of accommodating clinically relevant ARGs.

Despite extensive longitudinal sampling, the single-centre design limits the generalisability of our findings, while genomic characterisation of selected isolates may have underestimated plasmidome diversity. The mechanisms and selective pressures underlying plasmidome dynamics remain to be elucidated. Nevertheless, our findings reveal that long-term bacterial persistence can coexist with extensive genetic plasticity of plasmids and accessory resistance modules. They also highlight the contribution of poorly characterised and unclassified plasmid platforms to resistance gene pools and the prominence of metal resistance modules in plasmids with and without ARGs. Overlooked Enterobacteriaceae, such as *Phytobacter,* can thus constitute dynamic reservoirs of ARGs and MRGs. The diversity of bacterial hosts and genetic platforms may enhance the resilience of resistance gene pools, posing an additional challenge for AMR control. Understanding AMR dynamics in hospital water systems therefore requires consideration of environmental populations and their mobilomes beyond the major clinical pathogens.

## MATERIALS AND METHODS

### Sampling and identification

A prospective environmental surveillance study was conducted at Ramón y Cajal University Hospital, a 1,155-bed tertiary-care public hospital serving approximately 600,000 inhabitants in northern Madrid, Spain, to identify hospital water reservoirs of opportunistic pathogens. Three hospital areas were sampled. A 14-bed intensive care unit (ICU), with one sink per patient room and two nursing stations, was sampled longitudinally between March 2019 and July 2024. Samples were collected from water-associated sites (sink surfaces, drains and P-traps) and dry surfaces (bed rails, ventilator touchscreens and bedside containers) across four periods reflecting changes in ward function: Period A, pre-COVID-19 (March 2019–February 2020); Period B, COVID-19 patient care (July 2020–February 2021); Period C, temporary ward closure following patient relocation to a new ICU (July–December 2021); and Period D, repurposing of the former ICU as a blood collection unit (February 2022–July 2024). Additional sampling included four sinks in the male and female restrooms of the emergency waiting room (EWR) between March and May 2022 and twelve sinks in the Laboratory of Clinical Microbiology (LCM) between June and September 2023.

Surface samples were collected using polyurethane sponges pre-moistened with 10 mL HiCap Neutralizing Broth (EZ-10HC-PUR, EZ Reach™ Sponges, World Bioproducts). Drain biofilms were sampled using sterile swabs, whereas P-trap water was collected aseptically using sterile suction tubing and syringes into 50-mL sterile tubes. Samples were cultured on BD CHROMagar™ Orientation medium (Becton Dickinson) and selective media (BD CHROMagar™ ESBL Biplate and CHROMagar™ mSuperCARBA™), followed by incubation at 37°C for 48 h. Representative colonies were subcultured onto CHROMagar Orientation plates and identified by matrix-assisted laser desorption/ionization time-of-flight mass spectrometry (MALDI-TOF MS; MALDI Biotyper, Bruker). Isolates preliminarily identified as *Phytobacter* spp. (MALDI-TOF score ≥2.0) were selected for further characterisation and stored at −80°C in LB broth supplemented with 15% glycerol.

### Antimicrobial susceptibility testing

Antimicrobial susceptibility was determined by disk diffusion according to EUCAST guidelines using amoxicillin-clavulanic acid (20/10 μg), cefoxitin (30 μg), ceftazidime (10 μg), cefotaxime (5 μg), aztreonam (30 μg), temocillin (30 μg) and meropenem (10 μg). The double-disk synergy test (amoxicillin-clavulanic acid with cefotaxime, ceftazidime, cefepime, and aztreonam) was performed to screen for ESBL production. β-Lactam susceptibility profiles were used to screen for carbapenemase production. AmpC β-lactamase induction was screened using cefoxitin and imipenem (medium and strong inducers, respectively) with ampicillin, cefuroxime, cefotaxime, and ceftazidime as indicators ^30^. Results were interpreted according to EUCAST clinical breakpoints for Enterobacterales ^54^.

### Clonal typing

Isolates preliminarily identified as *Phytobacter* spp. were genotyped by pulsed-field gel electrophoresis (PFGE) following XbaI digestion (3,000 IU; Takara Bio Europe). Overnight cultures were embedded in 1% agarose plugs, lysed with EDTA–Tris-HCl–Sarkosyl buffer containing proteinase K, digested with XbaI for 4 h at 37°C, and separated by PFGE at 6 V/cm for 20 h using pulse times of 2.2–34.2 s. Clonal relationships were inferred from PFGE banding patterns, and isolates were assigned to pulsotypes (PTs) according to established criteria ^55^.

### Genome sequencing

Whole-genome sequencing (WGS) was performed on representative isolates selected according to their spatiotemporal distribution, pulsotype and antimicrobial resistance profile. For short-read sequencing, genomic DNA was extracted using the Chemagic MSM I system, libraries were prepared using the Nextera XT DNA Library Preparation Kit, and sequenced on Illumina NextSeq and NovaSeq X platforms (250-bp paired-end reads) at the Oxford Genomics Centre (Oxford, UK). For long-read sequencing, high-molecular-weight DNA was extracted using the Wizard® Genomic DNA Purification Kit and sequenced by Plasmidsaurus® using Oxford Nanopore Technologies (R10.4.1 flow cells, v14 chemistry).

### Genomic analysis

The 66 hospital genomes were analysed alongside 35 *Phytobacter* spp. genomes retrieved from NCBI database (accessed October 2025). Accession numbers, strain names, species designations, available metadata and the taxonomic assignments inferred in this study are provided in **Supplementary Table 1**.

#### Assembly and annotation

Short reads were quality-filtered using fastp v0.23.4 ^56^, whereas long reads were processed with Filtlong v0.4.1 (https://github.com/rrwick/Filtlong). Illumina reads were assembled with SPAdes v4.0.0 ^57^ and hybrid assemblies were generated with Unicycler v0.5.0 ^58^ and polished using Pilon v1.24 ^59^. Assembly quality was assessed using QUAST v5.3.0 ^60^, and genome annotation was performed with Bakta v1.11.0 ^61^.

#### Taxonomic assignment and gene flow analysis

Environmental isolates were initially identified by MALDI-TOF MS, and species assignments were subsequently evaluated using genome-based approaches. Genome-based taxonomic assignments were obtained using BARBET v0.1.1 ^28^, based on the Genome Taxonomy Database (GTDB, release 2018). Three complementary approaches were applied to further assess species boundaries and population structure, namely average nucleotide identity (ANI) ^62^, ConSpeciFix ^44^ and PopCOGenT ^45^. While ANI assesses genomic relatedness, ConSpeciFix and PopCOGenT use patterns of homologous recombination and recent gene flow, respectively, to infer species boundaries and population structure.

Pairwise ANI values were calculated with FastANI, using thresholds of > 95% ANI ^62^ and ≥ 90% alignment coverage ^63^ to delineate species clusters. Following the initial genomic analysis, additional ANI comparisons were performed between all genomes in our dataset and reference genomes of newly described *Phytobacter* species ^16,19^. Species boundaries were further assessed using ConSpeciFix v1.3.0 ^44^, which applies the biological species concept by assessing patterns of homologous recombination within the core genome. Single-copy orthologues present in ≥85% of genomes were aligned with MAFFT v7 ^64^ and concatenated. The ratio of homoplastic (h) to non-homoplastic (m) alleles (h/m) was used as a proxy for homologous recombination. Reductions in the h/m ratio following the introduction of test genomes into a recombining reference lineage were interpreted as evidence of restricted homologous gene flow.

Multiple reference–test combinations were examined. However, owing to the limited number of available *Phytobacter* genomes (67 *P. diazotrophicus* and 25 *P. ursingii* genomes at the time of analysis), the minimum recommended reference set of 15 genomes provided insufficient resolution for assessing recombination boundaries, particularly for *P. ursingii*. We therefore used all available *P. diazotrophicus* genomes (>25) as the reference lineage and sequentially assessed genomes from the other species as test lineages. Each analysis included one or two genomes from an alternative species.

Recent gene flow and population structure were independently assessed using PopCOGenT ^45^, which identifies shared genomic regions with greater sequence similarity than expected under clonal evolution. All 101 genomes were included in this analysis.

#### Pangenome and phylogenetic analysis

Pangenome analysis was performed using Panaroo v1.5.0 ^65^, generating core genome alignments after removal of paralogous genes and gene presence–absence matrices. Recombinant regions within the core genome alignments were identified and removed with Gubbins v3.4 ^66^, and maximum-likelihood phylogenies were reconstructed from recombination-filtered alignments using IQ-TREE v2.3.5 ^67^. Trees were visualised and annotated with iTOL ^68^.

Pairwise SNP distances were calculated using snp-dists v0.8.2 (https://github.com/tseemann/snp-dists) from recombination-filtered core genome alignments ^66^ and visualised as heatmaps. To further resolve genomic relatedness within the predominant sublineages of *P. diazotrophicus* and *P. ursingii*, hierarchical clustering was performed in Python v3.13.5 using the complete-linkage method implemented in SciPy v1.17.0 (https://scipy.org/). In the absence of established SNP thresholds for clonal relatedness in *Phytobacter*, thresholds of 40, 53 and 75 SNPs were explored to assess the stability of genomic groupings at different levels of resolution rather than to define fixed criteria for clonal identity. Gene presence–absence matrices were used to compare core and accessory genome composition among *Phytobacter* species. Ten random subsamples of 10 genomes per species were used to estimate the number of core genes (present in all sampled genomes) and highly conserved accessory genes (present in ≥90% but not all sampled genomes). Gene counts were normalised by the mean number of genes per genome to account for differences in genome size. The resulting proportions were compared among species using Yuen’s robust test for trimmed means (20% trimming), with p-values adjusted using the Benjamini–Hochberg false discovery rate (FDR) correction. Results were visualised using the R package ggstatsplot v0.13.1 (https://indrajeetpatil.github.io/ggstatsplot/).

#### Resistome analysis

Both iARGs and aARGs were identified using AMRFinderPlus v4.0.19 ^69^, while MRGs and biocide resistance genes (BRGs) were detected by BLASTp searches of predicted protein sequences against a custom database based on BacMet v2.0 ^70^ as previously described ^25^. *mer* operons and their associated transposons, when present, were classified by comparison with reference sequences available in the TnCentral database ^71^. Gene presence–absence matrices were visualised as heatmaps using the R package pheatmap. The genetic organisation of resistance determinants was characterised as previously described ^25^. The chromosomal or plasmid location of resistance determinants was established from genome assemblies and reconstructed plasmid sequences. Insertion sequences associated with resistance regions were identified using ISEScan ^72^.

### Plasmidome analysis

Plasmid sequences were initially reconstructed from hybrid genome assemblies using MOB-recon and characterised using MOB-typer, both implemented in MOB-suite ^73^. Plasmids were further classified into plasmid taxonomic units (PTUs) using COPLA2 ^35^, which assigns plasmids to reference-defined taxonomic groups based on ANI. Plasmids were also reconstructed from Illumina assemblies using gplasCC v1.0.1 ^74^. For this purpose, assembly graphs (GFA format) were combined with BLASTn alignments against complete plasmid sequences obtained from hybrid assemblies to distinguish plasmid-derived from chromosomal contigs. All reconstructed plasmids were reannotated with Bakta v1.11.0 ^61^ to ensure consistent gene annotation.

Gene presence–absence matrices were generated using the accnet function in PATO ^36^, applying a 70% similarity threshold. Pairwise Jaccard similarities were used to construct a *k*-nearest-neighbour network (k-NN; *k* = 10), in which each plasmid was linked to up to 10 of its most similar plasmids, provided that the Jaccard similarity exceeded 0.5 and the relative difference in plasmid size was below 50%. Plasmids were clustered into plasmid groups (PGs) using mclust ^36^ and the Louvain community detection algorithm implemented in igraph. Networks were visualised in Cytoscape and analysed in R using the tidygraph package, incorporating plasmid features including predicted mobility, replicon and relaxase types.

Plasmid gene synteny was compared and visualised using Clinker v0.0.32 ^75^, whereas gene content was represented as heatmaps. Pairwise ANI estimates and alignment coverage were used to further assess sequence relatedness among selected plasmids ^36^. Data processing and visualisation were performed using the tidyverse package in R.

## Supplementary Figures and Tables Legends

**Supplementary Fig. 1. Genomic relatedness among hospital-associated and publicly available *Phytobacter* genomes.** Heatmap of pairwise average nucleotide identity (ANI) values among 101 genomes, including *P. diazotrophicus*, *P. ursingii*, *P. massiliensis*, *P. palmae*, *P. cepae* and unclassified *Phytobacter* spp. from Ramón y Cajal University Hospital and the NCBI database. Hierarchical clustering dendrograms show relationships among genomes, while annotation bars indicate their origin (hospital environment or NCBI database) and genome-based species assignment.

**Supplementary Fig. 2. Genomic divergence and gene-flow-based species delimitation within the genus *Phytobacter*.** (A) Average nucleotide identity (ANI; mean ± SD) within and between four recognised species and two candidate species-level lineages. Within-group ANI was not calculated for candidate species B (one genome). (B) Restricted homologous gene flow inferred by ConSpeciFix using 66 *P. diazotrophicus* genomes as the reference and individually adding one representative genome from each of the other five groups. Numbers indicate final *h/m* ratios (homoplastic to non-homoplastic polymorphisms) for the full genome sets. Non-reference group sizes indicate the number of genomes in the taxonomic dataset, rather than the number tested. Gene flow among non-reference groups was not directly evaluated. (C) ConSpeciFix plots showing *h/m* ratios across genome subsets of increasing size. A single curve is consistent with a shared recombination network, whereas the emergence of a second curve with lower *h/m* ratios upon inclusion of a test genome indicates restricted homologous gene flow with the reference lineage, supporting their distinction as separate biological species. Dashed and dotted red lines indicate mean and maximum *h/m* ratios expected under convergent mutation alone, respectively. Pd, *P. diazotrophicus*; Pu, *P. ursingii*; Pp, *P. palmae*; Pm, *P. massiliensis*. The layout of panels A and B was adapted from Fig. 2 of Cobo-Simón et al. ^43^, published under the [Creative Commons Attribution 4.0 International licence](https://creativecommons.org/licenses/by/4.0/?utm_source=chatgpt.com). All data and analyses shown are from the present study. Candidate species A was subsequently assigned to *P. cepae* based on additional ANI comparisons with reference genomes of newly described *Phytobacter* species.

**Supplementary Fig. 3. Genomic relatedness among hospital-associated and publicly available *Phytobacter* genomes based on SNP distances.** Heatmap of pairwise single-nucleotide polymorphism (SNP) distances among 101 genomes, including *P. diazotrophicus*, *P. ursingii*, *P. massiliensis*, *P. palmae, P. cepae,* and unclassified *Phytobacter* spp. from Ramón y Cajal University Hospital and the NCBI database. Hierarchical clustering dendrograms show relationships among genomes, while annotation bars indicate their origin (hospital environment or NCBI database) and genome-based species assignment.

**Supplementary Fig. 4. Genomic diversity within persistent hospital-associated *Phytobacter* populations.** Heatmaps showing pairwise single-nucleotide polymorphism (SNP) distances among isolates from persistent hospital-associated populations of *P. ursingii* (A) and *P. diazotrophicus* (B). Colour scales indicate pairwise SNP distances. Annotation bars indicate the sampling period and ICU room.

**Supplementary Fig. 5. Comparison of core and accessory genome conservation in *P. diazotrophicus* and *P. ursingii*.** Violin plots showing the distributions of the proportions of core genes (A) and highly conserved accessory genes (B) obtained through repeated random subsampling of 10 genomes per species. Differences between species were assessed using Yuen’s test for trimmed means.

**Supplementary Fig. 6. Comparative genomic analysis of IncFII plasmids associated with the persistent *P. diazotrophicus* Pd-PT1 lineage.** Gene synteny comparisons of PG1 plasmids recovered from Pd-PT1 isolates, generated using Clinker ^75^. Connecting bands indicate homologous genes between plasmids. Heatmaps show gene presence–absence patterns and pairwise average nucleotide identity (ANI) values.

**Supplementary Fig. 7. Structural variation in antibiotic and metal resistance regions of PG1 plasmids.** Detailed gene synteny comparisons of antibiotic and metal resistance regions in PG1 plasmids from the *P. diazotrophicus* Pd-PT1 lineage, generated using Clinker ^75^. Connecting bands indicate homologous genes between plasmids.

**Supplementary Fig. 8. Genetic diversity and structural organisation of PG2 plasmids.** Gene synteny comparisons of PG2 and related plasmids carrying different combinations of IncFIC, rep_2203 and rep_2283 replicons from hospital-associated *P. diazotrophicus* and *P. ursingii* isolates and public databases, generated using Clinker ^75^. Heatmaps show plasmid gene presence–absence patterns and pairwise ANI values among the plasmids compared. Coloured squares alongside plasmid identifiers indicate the bacterial host species.

**Supplementary Fig. 9. Genetic diversity and structural organisation of PG4 plasmids.** Gene synteny comparisons of rep_2283-carrying plasmids recovered from the *P. ursingii* Pu-PT4 and Pu-PT2 lineages, generated using Clinker ^75^. Heatmaps show plasmid gene presence–absence patterns and pairwise ANI values among the plasmids compared.

**Supplementary Fig. 10. Genetic diversity and structural organisation of PG9 plasmids.** Gene synteny comparisons of rep_ 2283-carrying plasmids recovered from the *P. ursingii* Pu-PT4 lineage and related plasmids retrieved from public databases generated using Clinker ^75^. Heatmaps show plasmid gene presence–absence patterns and pairwise ANI values among the plasmids compared.

**Supplementary Table 1. Metadata and genetic characterisation of hospital-associated and publicly available *Phytobacter* genomes.** Sampling source, location, country, date of isolation, species identification, pulsotype (PT), and phylogenetic clade and subclade assignments.

**Supplementary Table 2. Metal and biocide resistance genes identified in *Phytobacter* genomes.** Resistance determinants identified using a custom-curated database based on BacMet v2.0 ^25,70^.

**Supplementary Table 3. Antibiotic resistance genes identified in *Phytobacter* genomes.** Intrinsic and acquired antibiotic resistance determinants identified using AMRFinderPlus ^69^.

**Supplementary Table 4. Plasmidome of hospital-associated *Phytobacter* isolates.** Plasmid sequences reconstructed from hospital-associated isolates and their classification based on replicon content, predicted mobility, plasmid taxonomic unit (PTU) assignment and gene content-based assignment to plasmid groups (PGs).

## DECLARATIONS

### Ethics approval and consent to participate

The environmental surveillance study was approved by the Ethics Committee of Ramón y Cajal University Hospital (approval number XXX). No human participants were directly involved in this study.

### Data availability

All sequence data generated in this study have been deposited in the European Nucleotide Archive (ENA) under the project accession number PRJEB132800. Additional data supporting the findings of this study are provided in the Supplementary Information.

### Author contributions

N.G.-P. performed the environmental sampling, the microbiological and molecular characterization of the isolates, and the bioinformatic and statistical analyses, prepared the figures and tables, and wrote the manuscript. M.C.-S. performed the gene flow analysis and contributed to manuscript writing, related figures and tables, and revision. C.L.-L. performed the metal resistance analysis and contributed to writing this section and manuscript revision. S.S.-C. contributed to environmental sampling, culture-based bacterial isolation and antimicrobial susceptibility testing. M.F.d.B. contributed to the initial genome-based taxonomic assignment of the isolates. S.A.-G. contributed to the ICU environmental sampling and microbial characterization. F.B. contributed to result’s discussion and manuscript revision. V.F.L. supervised and trained N.G.-P. in bioinformatics and contributed to the design of the bioinformatic and statistical analyses, data analysis and manuscript revision. T.M.C. designed and supervised the study, secured funding, and contributed to data analysis and manuscript writing. All authors have read and approved the final version of the manuscript.

## Acknowledgements

We thank Cruz Soriano and Raúl de Pablo (Department of Intensive Care Medicine, Ramón y Cajal University Hospital) for their assistance with environmental sampling and for providing valuable information on the organization and functioning of the ICU. We also thank Rafael Cantón (Department of Clinical Microbiology, Ramón y Cajal University Hospital) for facilitating environmental sampling in the Laboratory of Clinical Microbiology (LCM), and Leticia Olavarrieta (UCA-IRYCIS) for sequencing support.

## Use of generative AI and AI-assisted technologies

During the preparation of this manuscript, the authors used ChatGPT (OpenAI) and Grammarly to improve language and readability. The authors reviewed and edited the content as needed and take full responsibility for the final content of the manuscript.

