## Supplementary Tables for "Overlooked *Phytobacter* populations (Enterobacteriaceae) in hospital water systems constitute dynamic reservoirs of antibiotic and metal resistance plasmids"

**Supplementary Table 1. Metadata and genomic characterization of the *Phytobacter* isolates analized in this study.**

| ID | Accesion_n | Host | Sample | Origin | Country | Room | Date | MALDI-TOF_identification | NCBI_identification | GTDB_identification | Sequence | PT | Clade | Subclade | PopCoGenT | ConSpeciFix |
|---|---|---|---|---|---|---|---|---|---|---|---|---|---|---|---|---|
| 192 | - | EWR | Sink-P-trap | Hospital Environment | Spain | 15 | 2022-03-10 | *Phytobacter diazotrophicus* | - | *Phytobacter diazotrophicus* | Illumina | Pd-PT3 | 3 | 3.3C | 5.0 | *Phytobacter diazotrophicus* |
| 228 | - | EWR | Sink-drain | Hospital Environment | Spain | 15 | 2022-03-15 | *Phytobacter diazotrophicus* | - | *Phytobacter diazotrophicus* | Nanopore | Pd-PT4 | 3 | 3.3 | 1.0 | *Phytobacter diazotrophicus* |
| 248 | - | EWR | Sink-drain | Hospital Environment | Spain | 15 | 2022-03-15 | *Phytobacter ursingii* | - | *Phytobacter diazotrophicus* | Nanopore | Pu-PT4c | 3 | 3.3C | 5.0 | *Phytobacter diazotrophicus* |
| 290 | - | EWR | Sink-P-trap | Hospital Environment | Spain | 16 | 2022-05-18 | *Phytobacter diazotrophicus* | - | *Phytobacter diazotrophicus* | Illumina | Pd-PT3 | 3 | 3.3C | 5.0 | *Phytobacter diazotrophicus* |
| 296 | - | EWR | Sink-P-trap | Hospital Environment | Spain | 16 | 2022-05-18 | *Phytobacter diazotrophicus* | - | *Phytobacter diazotrophicus* | Nanopore | Pd-PT3 | 3 | 3.3C | 5.0 | *Phytobacter diazotrophicus* |
| 335 | - | EWR | Sink-P-trap | Hospital Environment | Spain | 17 | 2022-05-18 | *Phytobacter diazotrophicus* | - | *Phytobacter diazotrophicus* | Nanopore | Pd-PT6 | 3 | 3.3 | 14.0 | *Phytobacter diazotrophicus* |
| 386 | - | LCM | Sink-P-trap | Hospital Environment | Spain | 18 | 2023-06-13 | *Phytobacter ursingii* | - | *Phytobacter diazotrophicus* | Nanopore | - | 3 | 3.3 | 1.0 | *Phytobacter diazotrophicus* |
| 487 | - | ICU | Sink-drain | Hospital Environment | Spain | 12 | 2019-03-20 | *Phytobacter diazotrophicus* | - | *Phytobacter diazotrophicus* | Nanopore | Pd-PT1 | 3 | 3.3E | 1.1 | *Phytobacter diazotrophicus* |
| 522 | - | ICU | Sink-drain | Hospital Environment | Spain | 13 | 2019-03-20 | *Phytobacter diazotrophicus* | - | *Phytobacter diazotrophicus* | Nanopore | Pd-PT1 | 3 | 3.3E | 1.1 | *Phytobacter diazotrophicus* |
| 635 | - | ICU | Sink-drain | Hospital Environment | Spain | 3 | 2019-03-27 | *Phytobacter ursingii* | - | *Phytobacter ursingii* | Nanopore | Pu-PT4d | 3 | 3.2C | 0.0 | ? |
| 835 | - | ICU | Sink-drain | Hospital Environment | Spain | 12 | 2019-03-27 | *Phytobacter diazotrophicus* | - | *Phytobacter diazotrophicus* | Illumina | Pd-PT1 | 3 | 3.3E | 1.1 | *Phytobacter diazotrophicus* |
| 1166 | - | ICU | Sink-surface | Hospital Environment | Spain | 12 | 2019-04-04 | *Phytobacter diazotrophicus* | - | *Phytobacter diazotrophicus* | Nanopore | Pd-PT1 | 3 | 3.3E | 1.1 | *Phytobacter diazotrophicus* |
| 1433 | - | ICU | Sink-drain | Hospital Environment | Spain | 11 | 2019-04-10 | *Phytobacter ursingii* | - | *Phytobacter ursingii* | Illumina | Pu-PT4f | 3 | 3.2C | 0.0 | ? |
| 3234 | - | ICU | Sink-drain | Hospital Environment | Spain | 13 | 2019-06-05 | *Phytobacter diazotrophicus* | - | *Phytobacter diazotrophicus* | Illumina | Pd-PT1 | 3 | 3.3E | 1.1 | *Phytobacter diazotrophicus* |
| 4660 | - | ICU | Sink-drain | Hospital Environment | Spain | 11 | 2019-06-26 | *Phytobacter ursingii* | - | *Phytobacter ursingii* | Nanopore | Pu-PT4b | 3 | 3.2C | 0.0 | ? |
| 5691 | - | ICU | Sink-drain | Hospital Environment | Spain | 10 | 2019-03-06 | *Phytobacter ursingii* | - | *Phytobacter ursingii* | Nanopore | Pu-PT4e | 3 | 3.2C | 0.0 | ? |
| 5901 | - | ICU | Sink-drain | Hospital Environment | Spain | 7 | 2019-03-06 | *Phytobacter ursingii* | - | *Phytobacter ursingii* | Nanopore | Pu-PT4h | 3 | 3.2C | 0.0 | ? |
| 6322 | - | ICU | Sink-drain | Hospital Environment | Spain | 12 | 2019-10-04 | *Phytobacter diazotrophicus* | - | *Phytobacter diazotrophicus* | Illumina | Pd-PT1 | 3 | 3.3E | 1.1 | *Phytobacter diazotrophicus* |
| 7270 | - | ICU | Sink-drain | Hospital Environment | Spain | 12 | 2019-10-23 | *Phytobacter diazotrophicus* | - | *Phytobacter diazotrophicus* | Nanopore | Pd-PT1 | 3 | 3.3E | 1.1 | *Phytobacter diazotrophicus* |
| 10218 | - | ICU | Sink-surface | Hospital Environment | Spain | 8 | 2020-02-13 | *Phytobacter ursingii* | - | *Phytobacter ursingii* | Illumina | Pu-PT4e | 3 | 3.2C | 0.0 | ? |
| 10280 | - | ICU | Sink-drain | Hospital Environment | Spain | 12 | 2020-02-13 | *Phytobacter diazotrophicus* | - | *Phytobacter diazotrophicus* | Illumina | Pd-PT1 | 3 | 3.3E | 1.1 | *Phytobacter diazotrophicus* |
| 10282 | - | ICU | Sink-drain | Hospital Environment | Spain | 12 | 2020-02-13 | *Phytobacter diazotrophicus* | - | *Phytobacter diazotrophicus* | Illumina | Pd-PT1 | 3 | 3.3E | 1.1 | *Phytobacter diazotrophicus* |
| 10295 | - | ICU | Sink-drain | Hospital Environment | Spain | 13 | 2020-02-13 | *Phytobacter diazotrophicus* | - | *Phytobacter diazotrophicus* | Illumina | Pd-PT1 | 3 | 3.3E | 1.1 | *Phytobacter diazotrophicus* |
| 10426 | - | ICU | Sink-drain | Hospital Environment | Spain | 7 | 2020-02-27 | *Phytobacter ursingii* | - | *Phytobacter ursingii* | Nanopore | Pu-PT4e | 3 | 3.2C | 0.0 | ? |
| 10466 | - | ICU | Sink-drain | Hospital Environment | Spain | 10 | 2020-02-27 | *Phytobacter ursingii* | - | *Phytobacter ursingii* | Illumina | Pu-PT4e | 3 | 3.2C | 0.0 | ? |
| 11020 | - | ICU | Sink-surface | Hospital Environment | Spain | 4 | 2020-07-15 | *Phytobacter diazotrophicus* | - | *Phytobacter diazotrophicus* | Nanopore | Pd-PT1 | 3 | 3.3E | 1.1 | *Phytobacter diazotrophicus* |
| 12383 | - | ICU | Sink-surface | Hospital Environment | Spain | 13 | 2020-09-16 | *Phytobacter diazotrophicus* | - | *Phytobacter diazotrophicus* | Nanopore | Pd-PT1 | 3 | 3.3E | 1.1 | *Phytobacter diazotrophicus* |
| 12388 | - | ICU | Sink-surface | Hospital Environment | Spain | 13 | 2020-09-16 | *Phytobacter diazotrophicus* | - | *Phytobacter diazotrophicus* | Illumina | Pd-PT1 | 3 | 3.3E | 1.1 | *Phytobacter diazotrophicus* |
| 13643 | - | ICU | Sink-P-trap | Hospital Environment | Spain | 13 | 2020-11-05 | *Phytobacter diazotrophicus* | - | *Phytobacter diazotrophicus* | Nanopore | Pd-PT1 | 3 | 3.3E | 1.1 | *Phytobacter diazotrophicus* |
| 14244 | - | ICU | Sink-P-trap | Hospital Environment | Spain | 10 | 2021-02-22 | *Phytobacter ursingii* | - | *Phytobacter ursingii* | Nanopore | Pu-PT4i | 3 | 3.2C | 0.0 | ? |
| 14986 | - | ICU | Sink-drain | Hospital Environment | Spain | 10 | 2021-09-15 | *Phytobacter diazotrophicus* | - | *Phytobacter diazotrophicus* | Illumina | Pd-PT1 | 3 | 3.3E | 1.1 | *Phytobacter diazotrophicus* |
| 15009 | - | ICU | Sink-drain | Hospital Environment | Spain | 10 | 2021-09-15 | *Phytobacter ursingii* | - | *Phytobacter ursingii* | Nanopore | Pu-PT2 | 3 | 3.2A | 0.0 | ? |
| 15123 | - | ICU | Sink-drain | Hospital Environment | Spain | 11 | 2021-09-15 | *Phytobacter diazotrophicus* | - | *Phytobacter diazotrophicus* | Illumina | Pd-PT1 | 3 | 3.3E | 1.1 | *Phytobacter diazotrophicus* |
| 15682 | - | ICU | Sink-P-trap | Hospital Environment | Spain | 11 | 2021-09-16 | *Phytobacter ursingii* | - | *Phytobacter ursingii* | Illumina | Pu-PT2 | 3 | 3.2A | 0.0 | ? |
| 15787 | - | ICU | Sink-P-trap | Hospital Environment | Spain | 2 | 2021-11-04 | *Phytobacter diazotrophicus* | - | *Phytobacter diazotrophicus* | Nanopore | Pd-PT3 | 3 | 3.3 | 1.0 | *Phytobacter diazotrophicus* |
| 16004 | - | ICU | Sink-P-trap | Hospital Environment | Spain | 14 | 2021-11-05 | *Phytobacter ursingii* | - | *Phytobacter ursingii* | Nanopore | Pu-PT3 | 3 | 3.2B | 0.0 | ? |
| 16158 | - | ICU | Sink-P-trap | Hospital Environment | Spain | 3 | 2021-12-13 | *Phytobacter ursingii* | - | *Phytobacter ursingii* | Illumina | Pu-PT4b | 3 | 3.2C | 0.0 | ? |
| 16294 | - | ICU | Sink-P-trap | Hospital Environment | Spain | 10 | 2021-12-13 | *Phytobacter ursingii* | - | *Phytobacter ursingii* | Illumina | Pu-PT2 | 3 | 3.2A | 0.0 | ? |
| 16346 | - | ICU | Sink-P-trap | Hospital Environment | Spain | 12 | 2021-12-13 | *Phytobacter diazotrophicus* | - | *Phytobacter diazotrophicus* | Illumina | Pd-PT2 | 3 | 3.3B | 12.0 | *Phytobacter diazotrophicus* |
| 16510 | - | ICU | Sink-P-trap | Hospital Environment | Spain | 6 | 2022-02-23 | *Phytobacter diazotrophicus* | - | *Phytobacter diazotrophicus* | Nanopore | Pd-PT1 | 3 | 3.3E | 1.1 | *Phytobacter diazotrophicus* |
| 16962 | - | ICU | Sink-P-trap | Hospital Environment | Spain | 14 | 2022-02-23 | *Phytobacter diazotrophicus* | - | *Phytobacter diazotrophicus* | Nanopore | Pd-PT2 | 3 | 3.3B | 12.0 | *Phytobacter diazotrophicus* |
| 17102 | - | ICU | Sink-P-trap | Hospital Environment | Spain | 3 | 2022-04-21 | *Phytobacter ursingii* | - | *Phytobacter ursingii* | Illumina | Pu-PT4b | 3 | 3.2C | 0.0 | ? |
| 17108 | - | ICU | Sink-P-trap | Hospital Environment | Spain | 3 | 2022-04-21 | *Phytobacter ursingii* | - | *Phytobacter ursingii* | Nanopore | Pu-PT4b | 3 | 3.2C | 0.0 | ? |
| 17232 | - | ICU | Sink-P-trap | Hospital Environment | Spain | 6 | 2022-04-21 | *Phytobacter diazotrophicus* | - | *Phytobacter diazotrophicus* | Illumina | Pd-PT1 | 3 | 3.3E | 1.1 | *Phytobacter diazotrophicus* |
| 17444 | - | ICU | Sink-P-trap | Hospital Environment | Spain | 10 | 2022-04-21 | *Phytobacter ursingii* | - | *Phytobacter ursingii* | Illumina | Pu-PT2 | 3 | 3.2A | 0.0 | ? |
| 17458 | - | ICU | Sink-P-trap | Hospital Environment | Spain | 10 | 2022-04-21 | *Phytobacter diazotrophicus* | - | *Phytobacter diazotrophicus* | Illumina | Pd-PT1 | 3 | 3.3E | 1.1 | *Phytobacter diazotrophicus* |
| 17496 | - | ICU | Sink-P-trap | Hospital Environment | Spain | 11 | 2022-04-21 | *Phytobacter ursingii* | - | *Phytobacter ursingii* | Nanopore | Pu-PT2 | 3 | 3.2A | 0.0 | ? |
| 17614 | - | ICU | Sink-P-trap | Hospital Environment | Spain | 13 | 2022-04-21 | *Phytobacter diazotrophicus* | - | *Phytobacter diazotrophicus* | Illumina | Pd-PT2 | 3 | 3.3B | 12.0 | *Phytobacter diazotrophicus* |
| 17956 | - | ICU | Sink-P-trap | Hospital Environment | Spain | 10 | 2022-07-04 | *Phytobacter ursingii* | - | *Phytobacter diazotrophicus* | Nanopore | Pd-PT5 | 3 | 3.3A | 1.1 | *Phytobacter diazotrophicus* |
| 18280 | - | ICU | Sink-P-trap | Hospital Environment | Spain | 12 | 2022-10-04 | *Phytobacter diazotrophicus* | - | *Phytobacter diazotrophicus* | Nanopore | Pd-PT2 | 3 | 3.3B | 12.0 | *Phytobacter diazotrophicus* |
| 18618 | - | ICU | Sink-P-trap | Hospital Environment | Spain | 3 | 2023-03-07 | *Phytobacter ursingii* | - | *Phytobacter diazotrophicus* | Nanopore | Pd-PT7 | 3 | 3.3 | 1.2 | *Phytobacter diazotrophicus* |
| 18674 | - | ICU | Sink-P-trap | Hospital Environment | Spain | 6 | 2023-03-07 | *Phytobacter diazotrophicus* | - | *Phytobacter diazotrophicus* | Illumina | Pd-PT1 | 3 | 3.3E | 1.1 | *Phytobacter diazotrophicus* |
| 18681 | - | ICU | Sink-P-trap | Hospital Environment | Spain | 6 | 2023-03-07 | *Phytobacter diazotrophicus* | - | *Phytobacter diazotrophicus* | Nanopore | Pd-PT1 | 3 | 3.3E | 1.1 | *Phytobacter diazotrophicus* |
| 18732 | - | ICU | Sink-P-trap | Hospital Environment | Spain | 11 | 2023-03-07 | *Phytobacter diazotrophicus* | - | *Phytobacter diazotrophicus* | Illumina | Pd-PT1 | 3 | 3.3E | 1.1 | *Phytobacter diazotrophicus* |
| 18754 | - | ICU | Sink-P-trap | Hospital Environment | Spain | 13 | 2023-03-07 | *Phytobacter diazotrophicus* | - | *Phytobacter diazotrophicus* | Illumina | Pd-PT2 | 3 | 3.3B | 12.0 | *Phytobacter diazotrophicus* |
| 18791 | - | ICU | Sink-P-trap | Hospital Environment | Spain | 14 | 2023-03-07 | *Phytobacter diazotrophicus* | - | *Phytobacter diazotrophicus* | Illumina | Pd-PT2 | 3 | 3.3B | 12.0 | *Phytobacter diazotrophicus* |
| 18794 | - | ICU | Sink-P-trap | Hospital Environment | Spain | 14 | 2023-03-07 | *Phytobacter diazotrophicus* | - | *Phytobacter diazotrophicus* | Nanopore | Pd-PT2 | 3 | 3.3B | 12.0 | *Phytobacter diazotrophicus* |
| 18828 | - | ICU | Sink-drain | Hospital Environment | Spain | 1 | 2023-03-07 | *Phytobacter diazotrophicus* | - | *Phytobacter diazotrophicus* | Nanopore | Pd-PT1a | 3 | 3.3E | 1.1 | *Phytobacter diazotrophicus* |
| 19131 | - | ICU | Sink-P-trap | Hospital Environment | Spain | 10 | 2023-03-07 | *Phytobacter diazotrophicus* | - | *Phytobacter diazotrophicus* | Illumina | Pd-PT1 | 3 | 3.3E | 1.1 | *Phytobacter diazotrophicus* |
| 19278 | - | ICU | Sink-P-trap | Hospital Environment | Spain | 4 | 2023-05-08 | *Phytobacter ursingii* | - | *Phytobacter ursingii* | Nanopore | Pu-PT4a | 3 | 3.2C | 0.0 | ? |
| 19536 | - | ICU | Sink-P-trap | Hospital Environment | Spain | 14 | 2023-05-08 | *Phytobacter diazotrophicus* | - | *Phytobacter diazotrophicus* | Illumina | Pd-PT2 | 3 | 3.3B | 12.0 | *Phytobacter diazotrophicus* |
| 20006 | - | ICU | Sink-P-trap | Hospital Environment | Spain | 6 | 2023-12-04 | *Phytobacter diazotrophicus* | - | *Phytobacter diazotrophicus* | Illumina | Pd-PT1 | 3 | 3.3E | 1.1 | *Phytobacter diazotrophicus* |
| 20165 | - | ICU | Sink-P-trap | Hospital Environment | Spain | 8 | 2023-12-04 | *Phytobacter ursingii* | - | *Phytobacter diazotrophicus* | Illumina | - | 3 | 3.3 | 1.1 | *Phytobacter diazotrophicus* |
| 17110.2 | - | ICU | Sink-P-trap | Hospital Environment | Spain | 3 | 2022-04-21 | *Phytobacter ursingii* | - | *Phytobacter ursingii* | Nanopore | Pu-PT4d | 3 | 3.2C | 0.0 | ? |
| 1818.2 | - | ICU | Sink-P-trap | Hospital Environment | Spain | 9 | 2019-04-24 | *Phytobacter ursingii* | - | *Phytobacter ursingii* | Nanopore | Pu-PT4i | 3 | 3.2C | 0.0 | ? |
| 5218b | - | ICU | Sink-drain | Hospital Environment | Spain | 14 | 2019-07-03 | *Phytobacter ursingii* | - | *Phytobacter ursingii* | Nanopore | Pu-PT4 | 3 | 3.2C | 0.0 | ? |
| Pd_GCA_012923785.1 | GCF_012923785.1 | Plant | Rhizosphere | NCBI-database | United Arab | - | 2019 | - | *Phytobacter diazotrophicus* | *Phytobacter diazotrophicus* | Illumina | - | 3 | 3.3E | 1.1 | *Phytobacter diazotrophicus* |
| Pd_GCA_019802325.1 | GCF_019802325.1 | Plant | Rhizosphere | NCBI-database | Brazil | - | 2015 | - | *Phytobacter diazotrophicus* | *Phytobacter diazotrophicus* | Illumina | - | 3 | 3.3C | 15.0 | *Phytobacter diazotrophicus* |
| Pd_GCA_021654695.1 | GCF_021654695.1 | - | - | NCBI-database | Japan | - | 2020 | - | *Phytobacter diazotrophicus* | *Phytobacter diazotrophicus* | Illumina | - | 3 | 3.3A | 1.1 | *Phytobacter diazotrophicus* |
| Pd_GCA_028369175.1 | GCF_028369175.1 | Food | Milk water facet | NCBI-database | Singapore | - | 2022 | - | *Phytobacter diazotrophicus* | *Phytobacter diazotrophicus* | Illumina | - | 3 | 3.3C | 5.0 | *Phytobacter diazotrophicus* |
| Pd_GCA_028369185.1 | GCF_028369185.1 | Food | Milk water facet | NCBI-database | Singapore | - | 2022 | - | *Phytobacter diazotrophicus* | *Phytobacter diazotrophicus* | Illumina | - | 3 | 3.3C | 5.0 | *Phytobacter diazotrophicus* |
| Pd_GCA_030296955.1 | GCF_030296955.1 | - | - | NCBI-database | Japan | - | 2020 | - | *Phytobacter diazotrophicus* | *Phytobacter diazotrophicus* | Illumina | - | 3 | 3.3A | 1.1 | *Phytobacter diazotrophicus* |
| Pd_GCA_030296975.1 | GCF_030296975.1 | - | - | NCBI-database | Japan | - | 2020 | - | *Phytobacter diazotrophicus* | *Phytobacter diazotrophicus* | Illumina | - | 3 | 3.3A | 1.1 | *Phytobacter diazotrophicus* |
| Pd_GCA_030296995.1 | GCF_030296995.1 | - | - | NCBI-database | Japan | - | 2020 | - | *Phytobacter diazotrophicus* | *Phytobacter diazotrophicus* | Illumina | - | 3 | 3.3A | 1.1 | *Phytobacter diazotrophicus* |
| Pd_GCA_032842585.1 | GCF_032842585.1 | Human | Urine | NCBI-database | - | - | 2022 | - | *Phytobacter diazotrophicus* | *Phytobacter diazotrophicus* | Illumina | - | 3 | 3.3 | 1.0 | *Phytobacter diazotrophicus* |
| Pd_GCA_032842615.1 | GCF_032842615.1 | Human | Rectal cavity | NCBI-database | - | - | 2021 | - | *Phytobacter diazotrophicus* | *Phytobacter diazotrophicus* | Illumina | - | 3 | 3.3D | 1.1 | *Phytobacter diazotrophicus* |
| Pd_GCA_036903555.1 | GCF_036903555.1 | Human | Blood | NCBI-database | - | - | 2023 | - | *Phytobacter diazotrophicus* | *Phytobacter diazotrophicus* | Illumina | - | 3 | 3.3C | 5.0 | *Phytobacter diazotrophicus* |
| Pd_GCA_036947365.1 | GCF_036947365.1 | Human | Feces swab | NCBI-database | - | - | 2018 | - | *Phytobacter diazotrophicus* | *Phytobacter diazotrophicus* | Illumina | - | 3 | 3.3 | 13.0 | *Phytobacter diazotrophicus* |
| Pd_GCA_036948165.1 | GCF_036948165.1 | Human | Perianal swab | NCBI-database | - | - | 2018 | - | *Phytobacter diazotrophicus* | *Phytobacter diazotrophicus* | Illumina | - | 3 | 3.3D | 1.1 | *Phytobacter diazotrophicus* |
| Pd_GCA_036952665.1 | GCF_036952665.1 | Human | Feces swab | NCBI-database | - | - | 2019 | - | *Phytobacter diazotrophicus* | *Phytobacter diazotrophicus* | Illumina | - | 3 | 3.3 | 6.0 | *Phytobacter diazotrophicus* |
| Pd_GCA_036953185.1 | GCF_036953185.1 | Human | Feces swab | NCBI-database | - | - | 2019 | - | *Phytobacter diazotrophicus* | *Phytobacter diazotrophicus* | Illumina | - | 3 | 3.3 | 16.0 | *Phytobacter diazotrophicus* |
| Pd_GCA_036954205.1 | GCF_036954205.1 | Human | Feces swab | NCBI-database | - | - | 2018 | - | *Phytobacter diazotrophicus* | *Phytobacter diazotrophicus* | Illumina | - | 3 | 3.3E | 1.1 | *Phytobacter diazotrophicus* |
| Pd_GCA_036958125.1 | GCF_036958125.1 | Human | Feces swab | NCBI-database | Belgium | - | 2019 | - | *Phytobacter diazotrophicus* | *Phytobacter diazotrophicus* | Illumina | - | 3 | 3.3 | 1.1 | *Phytobacter diazotrophicus* |
| Pd_GCA_037199065.1 | GCF_037199065.1 | Food | Ice cream | NCBI-database | Italy | - | 2021 | - | *Phytobacter diazotrophicus* | *Phytobacter diazotrophicus* | Illumina | - | 3 | 3.3C | 5.0 | *Phytobacter diazotrophicus* |
| Pm_GCA_000321045.2 | GCF_000321045.1 | Human | Stool | NCBI-database | Senegal | - | 2013 | - | *Phytobacter massiliensis* | *Phytobacter massiliensis* | Illumina | - | 1 | 1 | 4.0 | ? |
| Pm_GCA_902374985.1 | GCF_902374985.1 | Human | Gut | NCBI-database | - | - | 2019 | - | *Phytobacter massiliensis* | *Phytobacter massiliensis* | Illumina | - | 1 | 1 | 4.0 | ? |
| Pm_GCA_945952535.1 | GCA_945952535.1 | Animal | Feces | NCBI-database | China | - | 2019 | - | *Phytobacter massiliensis* | *Phytobacter diazotrophicus* | Illumina | - | 3 | 3.3D | 1.1 | *Phytobacter diazotrophicus* |
| Pp_GCA_039409775.1 | GCF_039409775.1 | Human | - | NCBI-database | - | - | 2022 | - | *Phytobacter palmae* | *Phytobacter palmae* | Illumina | - | 3 | 3.1 | 3.0 | ? |

| | | | | | | | | | | | | | | | | |
|---|---|---|---|---|---|---|---|---|---|---|---|---|---|---|---|---|
| Pp_GCA_900112785.1 | GCF_900112785.1 | - | - | NCBI-database | - | - | - | - | *Phytobacter palmae* | *Phytobacter palmae* | Illumina | - | 3 | 3.1 | 3.0 | ? |
| Pspp_GCA_003073275.1 | GCF_003073275.1 | Animal | Intestinal | NCBI-database | China | - | 2017 | - | *Phytobacter spp* | *Phytobacter diazotrophicus* | Illumina | - | 3 | 3.3 | 1.2 | *Phytobacter diazotrophicus* |
| Pspp_GCA_003925915.1 | GCF_003925915.1 | Human | Ascites | NCBI-database | Japan | - | 2015 | - | *Phytobacter spp* | *Phytobacter diazotrophicus* | Illumina | - | 3 | 3.3A | 1.1 | *Phytobacter diazotrophicus* |
| Pspp_GCA_019242485.1 | GCF_019242485.1 | Plant | Rhizosphere | NCBI-database | Brasil | - | 2017 | - | *Phytobacter spp* | *Phytobacter diazotrophicus* | Illumina | - | 3 | 3.3 | 8.0 | *Phytobacter diazotrophicus* |
| Pspp_GCA_031985045.1 | GCA_031985045.1 | Urban | - | NCBI-database | USA | - | 2013 | - | *Phytobacter spp* | *Phytobacter spp* | Illumina | - | 2 | 2 | 2.0 | ? |
| Pspp_GCA_032065105.1 | GCA_032065105.1 | Urban | Urban | NCBI-database | USA | - | 2013 | - | *Phytobacter spp* | *Phytobacter spp* | Illumina | - | 2 | 2 | 2.0 | ? |
| Pspp_GCA_032073525.1 | GCA_032073525.1 | Urban | - | NCBI-database | USA | - | 2013 | - | *Phytobacter spp* | *Phytobacter spp* | Illumina | - | 2 | 2 | 2.0 | ? |
| Pspp_GCA_032074825.1 | GCA_032074825.1 | Urban | Urban | NCBI-database | USA | - | 2013 | - | *Phytobacter spp* | *Phytobacter spp* | Illumina | - | 2 | 2 | 2.0 | ? |
| Pspp_GCA_040578655.1 | GCF_040578655.1 | Plant | Rice | NCBI-database | India | - | 2021 | - | *Phytobacter spp* | *Phytobacter diazotrophicus* | Illumina | - | 3 | 3.3 | 7.0 | *Phytobacter diazotrophicus* |
| Pspp_GCA_965644225.1 | GCF_965644225.1 | - | - | NCBI-database | Vietnam | - | 2018 | - | *Phytobacter spp* | *Phytobacter spp* | Illumina | - | 2 | 2 | 9.0 | ? |
| Pu_GCA_001022135.1 | GCF_001022135.1 | Human | Perirectal | NCBI-database | USA | - | 2009 | - | *Phytobacter urisingii* | *Phytobacter ursingii* | Illumina | - | 3 | 3.2B | 0.0 | ? |
| Pu_GCA_032842555.1 | GCF_032842555.1 | Human | Blood | NCBI-database | Argentina | - | 2016 | - | *Phytobacter urisingii* | *Phytobacter ursingii* | Illumina | - | 3 | 3.2 | 11.0 | ? |
| Pu_GCA_039409865.1 | GCF_039409865.1 | Human | - | NCBI-database | Thailand | - | 2022 | - | *Phytobacter urisingii* | *Phytobacter ursingii* | Illumina | - | 3 | 3.2 | 10.0 | ? |

**Supplementary Table 2. Metal and biocide resistance genes identified using a curated database**

| Sequence_ID | Gene | Species | PT | PG | qseqid | sseqid | pident | length | mismatch | gapopen | qstart | qend | sstart | send | evalue | bitscore | qcovs | sseqid_original |
|---|---|---|---|---|---|---|---|---|---|---|---|---|---|---|---|---|---|---|
| 10218_plasmid_0 | fecA | *Phytobacter ursingii* | Pu-PT4e | 18 | EJEOOJ_0052 | sp\|P13036\|FECA_ECOLI | 98.837 | 774 | 9 | 0 | 1 | 774 | 1 | 774 | 0 | 1577 | 100 | sp\|P13036\|FECA_ECOLI |
| 10218_plasmid_0 | fecB | *Phytobacter ursingii* | Pu-PT4e | 18 | EJEOOJ_0053 | sp\|P15028\|FECB_ECOLI | 95.333 | 300 | 14 | 0 | 1 | 300 | 1 | 300 | 0 | 581 | 100 | sp\|P15028\|FECB_ECOLI |
| 10218_plasmid_0 | fecC | *Phytobacter ursingii* | Pu-PT4e | 18 | EJEOOJ_0054 | sp\|P15030\|FECC_ECOLI | 96.687 | 332 | 11 | 0 | 1 | 332 | 1 | 332 | 0 | 624 | 100 | sp\|P15030\|FECC_ECOLI |
| 10218_plasmid_0 | fecD | *Phytobacter ursingii* | Pu-PT4e | 18 | EJEOOJ_0055 | BAC0163\|fecD\|sp\|P15029\|FECD_ECOLI | 91.509 | 318 | 27 | 0 | 1 | 318 | 1 | 318 | 0 | 540 | 100 | BAC0163\|fecD\|sp\|P15029\|FECD_ECOLI |
| 10218_plasmid_0 | fecE | *Phytobacter ursingii* | Pu-PT4e | 18 | EJEOOJ_0056 | tr\|A0ABT5CZL2\|A0ABT5CZL2_9ENTR | 100 | 255 | 0 | 0 | 1 | 255 | 1 | 255 | 0 | 519 | 100 | tr\|A0ABT5CZL2\|A0ABT5CZL2_9ENTR |
| 10218_plasmid_0 | fecI | *Phytobacter ursingii* | Pu-PT4e | 18 | EJEOOJ_0050 | sp\|P23484\|FECI_ECOLI | 97.11 | 173 | 5 | 0 | 1 | 173 | 1 | 173 | 2.8e-125 | 345 | 100 | sp\|P23484\|FECI_ECOLI |
| 10218_plasmid_0 | fecR | *Phytobacter ursingii* | Pu-PT4e | 18 | EJEOOJ_0051 | sp\|P23485\|FECR_ECOLI | 98.423 | 317 | 5 | 0 | 1 | 317 | 1 | 317 | 0 | 633 | 100 | sp\|P23485\|FECR_ECOLI |
| 10218_plasmid_0 | merA | *Phytobacter ursingii* | Pu-PT4e | 18 | EJEOOJ_0016 | sp\|P94702\|MERA_ENTAG | 99.643 | 561 | 2 | 0 | 1 | 561 | 1 | 561 | 0 | 1133 | 100 | sp\|P94702\|MERA_ENTAG |
| 10218_plasmid_0 | merA | *Phytobacter ursingii* | Pu-PT4e | 18 | EJEOOJ_0103 | sp\|P08332\|MERA_SHIFL | 99.645 | 564 | 2 | 0 | 1 | 564 | 1 | 564 | 0 | 1135 | 100 | sp\|P08332\|MERA_SHIFL |
| 10218_plasmid_0 | merC | *Phytobacter ursingii* | Pu-PT4e | 18 | EJEOOJ_0015 | BAC0664\|merC\|tr\|O66048\|O66048_PSEST | 80.142 | 141 | 28 | 0 | 1 | 141 | 1 | 141 | 2,01E-63 | 226 | 100 | BAC0664\|merC\|tr\|O66048\|O66048_PSEST |
| 10218_plasmid_0 | merC | *Phytobacter ursingii* | Pu-PT4e | 18 | EJEOOJ_0104 | sp\|Q50919\|MERC_SHIFL | 100 | 140 | 0 | 0 | 1 | 140 | 1 | 140 | 1,47E-83 | 277 | 100 | sp\|Q50919\|MERC_SHIFL |
| 10218_plasmid_0 | merD | *Phytobacter ursingii* | Pu-PT4e | 18 | EJEOOJ_0017 | sp\|P0A2Q7\|MERD_ENTAG | 100 | 121 | 0 | 0 | 1 | 121 | 1 | 121 | 1.72e-83 | 235 | 100 | sp\|P0A2Q7\|MERD_ENTAG |
| 10218_plasmid_0 | merD | *Phytobacter ursingii* | Pu-PT4e | 18 | EJEOOJ_0102 | sp\|P20102\|MERD_SHIFL | 99.167 | 120 | 1 | 0 | 1 | 120 | 1 | 120 | 1.89e-82 | 232 | 100 | sp\|P20102\|MERD_SHIFL |
| 10218_plasmid_0 | merE | *Phytobacter ursingii* | Pu-PT4e | 18 | EJEOOJ_0018 | BAC0672\|merE\|tr\|Q79BE4\|Q79BE4_PSEST | 96.154 | 78 | 3 | 0 | 1 | 78 | 1 | 78 | 2,00E-51 | 150 | 100 | BAC0672\|merE\|tr\|Q79BE4\|Q79BE4_PSEST |
| 10218_plasmid_0 | merE | *Phytobacter ursingii* | Pu-PT4e | 18 | EJEOOJ_0101 | sp\|Q7AKA4\|MERE_SHIFL | 100 | 78 | 0 | 0 | 1 | 78 | 1 | 78 | 6.93e-53 | 154 | 100 | sp\|Q7AKA4\|MERE_SHIFL |
| 10218_plasmid_0 | merP | *Phytobacter ursingii* | Pu-PT4e | 18 | EJEOOJ_0014 | sp\|P0A218\|MERP_ENTCL | 100 | 91 | 0 | 0 | 1 | 91 | 1 | 91 | 9,90E-49 | 182 | 100 | sp\|P0A218\|MERP_ENTCL |
| 10218_plasmid_0 | merP | *Phytobacter ursingii* | Pu-PT4e | 18 | EJEOOJ_0105 | sp\|P04129\|MERP_SHIFL | 100 | 91 | 0 | 0 | 1 | 91 | 1 | 91 | 1.16e-61 | 177 | 100 | sp\|P04129\|MERP_SHIFL |
| 10218_plasmid_0 | merR | *Phytobacter ursingii* | Pu-PT4e | 18 | EJEOOJ_0012 | BAC0689\|merR\|tr\|Q934S8\|Q934S8_THIFE | 88.742 | 151 | 17 | 0 | 1 | 151 | 1 | 151 | 1.76e-98 | 275 | 100 | BAC0689\|merR\|tr\|Q934S8\|Q934S8_THIFE |
| 10218_plasmid_0 | merR | *Phytobacter ursingii* | Pu-PT4e | 18 | EJEOOJ_0107 | sp\|P0A2Q9\|MERR_SHIFL | 100 | 144 | 0 | 0 | 1 | 144 | 1 | 144 | 2,18E-90 | 295 | 100 | sp\|P0A2Q9\|MERR_SHIFL |
| 10218_plasmid_0 | merT | *Phytobacter ursingii* | Pu-PT4e | 18 | EJEOOJ_0013 | sp\|P94700\|MERT_ENTAG | 100 | 126 | 0 | 0 | 1 | 126 | 1 | 126 | 2,49E-73 | 250 | 100 | sp\|P94700\|MERT_ENTAG |
| 10218_plasmid_0 | merT | *Phytobacter ursingii* | Pu-PT4e | 18 | EJEOOJ_0106 | BAC0693\|merT\|tr\|Q79F00\|Q79F00_9PSED | 100 | 116 | 0 | 0 | 1 | 116 | 1 | 116 | 1.86e-80 | 227 | 100 | BAC0693\|merT\|tr\|Q79F00\|Q79F00_9PSED |
| 10218_plasmid_1 | arsA | *Phytobacter ursingii* | Pu-PT4e | 13 | JEODKL_0237 | BAC0030\|arsA\|sp\|P52145\|ARSA2_ECOLX | 99.142 | 583 | 5 | 0 | 1 | 583 | 1 | 583 | 0 | 1181 | 100 | BAC0030\|arsA\|sp\|P52145\|ARSA2_ECOLX |
| 10218_plasmid_1 | arsB | *Phytobacter ursingii* | Pu-PT4e | 13 | JEODKL_0238 | BAC0576\|arsB\|sp\|P52146\|ARSB2_ECOLX | 99.534 | 429 | 2 | 0 | 1 | 429 | 1 | 429 | 0 | 822 | 100 | BAC0576\|arsB\|sp\|P52146\|ARSB2_ECOLX |
| 10218_plasmid_1 | arsC | *Phytobacter ursingii* | Pu-PT4e | 13 | JEODKL_0239 | BAC0583\|arsC\|sp\|P52147\|ARSC2_ECOLX | 99.291 | 141 | 1 | 0 | 1 | 141 | 1 | 141 | 1.43e-102 | 285 | 100 | BAC0583\|arsC\|sp\|P52147\|ARSC2_ECOLX |
| 10218_plasmid_1 | arsD | *Phytobacter ursingii* | Pu-PT4e | 13 | JEODKL_0236 | BAC0587\|arsD\|sp\|P52148\|ARSD2_ECOLX | 98.333 | 120 | 2 | 0 | 1 | 120 | 1 | 120 | 1,76E-71 | 245 | 100 | BAC0587\|arsD\|sp\|P52148\|ARSD2_ECOLX |
| 10218_plasmid_1 | arsR | *Phytobacter ursingii* | Pu-PT4e | 13 | JEODKL_0235 | BAC0591\|arsR\|sp\|P52144\|ARSR2_ECOLX | 100 | 117 | 0 | 0 | 1 | 117 | 1 | 117 | 2.09e-84 | 237 | 100 | BAC0591\|arsR\|sp\|P52144\|ARSR2_ECOLX |
| 10218_plasmid_1 | pcoA | *Phytobacter ursingii* | Pu-PT4e | 13 | JEODKL_0211 | BAC0303\|pcoA\|sp\|Q47452\|PCOA_ECOLX | 100 | 605 | 0 | 0 | 1 | 605 | 1 | 605 | 0 | 1255 | 100 | BAC0303\|pcoA\|sp\|Q47452\|PCOA_ECOLX |
| 10218_plasmid_1 | pcoB | *Phytobacter ursingii* | Pu-PT4e | 13 | JEODKL_0210 | BAC0304\|pcoB\|sp\|Q47453\|PCOB_ECOLX | 99.662 | 296 | 1 | 0 | 3 | 298 | 1 | 296 | 0 | 608 | 99 | BAC0304\|pcoB\|sp\|Q47453\|PCOB_ECOLX |
| 10218_plasmid_1 | pcoC | *Phytobacter ursingii* | Pu-PT4e | 13 | JEODKL_0209 | BAC0305\|pcoC\|sp\|Q47454\|PCOC_ECOLX | 100 | 126 | 0 | 0 | 1 | 126 | 1 | 126 | 1,04E-75 | 256 | 100 | BAC0305\|pcoC\|sp\|Q47454\|PCOC_ECOLX |
| 10218_plasmid_1 | pcoD | *Phytobacter ursingii* | Pu-PT4e | 13 | JEODKL_0208 | BAC0306\|pcoD\|sp\|Q47455\|PCOD_ECOLX | 100 | 309 | 0 | 0 | 1 | 309 | 1 | 309 | 0 | 612 | 100 | BAC0306\|pcoD\|sp\|Q47455\|PCOD_ECOLX |
| 10218_plasmid_1 | pcoE | *Phytobacter ursingii* | Pu-PT4e | 13 | JEODKL_0205 | BAC0307\|pcoE\|sp\|Q47459\|PCOE_ECOLX | 90.972 | 144 | 13 | 0 | 1 | 144 | 1 | 144 | 1.94e-83 | 237 | 100 | BAC0307\|pcoE\|sp\|Q47459\|PCOE_ECOLX |
| 10218_plasmid_1 | pcoR | *Phytobacter ursingii* | Pu-PT4e | 13 | JEODKL_0207 | BAC0308\|pcoR\|sp\|Q47456\|PCOR_ECOLX | 100 | 226 | 0 | 0 | 1 | 226 | 1 | 226 | 6,75E-153 | 457 | 100 | BAC0308\|pcoR\|sp\|Q47456\|PCOR_ECOLX |
| 10218_plasmid_1 | pcoS | *Phytobacter ursingii* | Pu-PT4e | 13 | JEODKL_0206 | BAC0309\|pcoS\|sp\|Q47457\|PCOS_ECOLX | 98.712 | 466 | 6 | 0 | 1 | 466 | 1 | 466 | 0 | 945 | 100 | BAC0309\|pcoS\|sp\|Q47457\|PCOS_ECOLX |
| 10218_plasmid_1 | silA | *Phytobacter ursingii* | Pu-PT4e | 13 | JEODKL_0218 | BAC0341\|silA\|sp\|Q9ZHC9\|SILA_SALTM | 99.141 | 1048 | 9 | 0 | 1 | 1048 | 1 | 1048 | 0 | 2103 | 100 | BAC0341\|silA\|sp\|Q9ZHC9\|SILA_SALTM |
| 10218_plasmid_1 | silB | *Phytobacter ursingii* | Pu-PT4e | 13 | JEODKL_0219 | BAC0342\|silB\|sp\|Q9ZHD0\|SILB_SALTM | 96.047 | 430 | 17 | 0 | 1 | 430 | 1 | 430 | 0 | 857 | 100 | BAC0342\|silB\|sp\|Q9ZHD0\|SILB_SALTM |
| 10218_plasmid_1 | silC | *Phytobacter ursingii* | Pu-PT4e | 13 | JEODKL_0221 | BAC0343\|silC\|sp\|Q9ZHD2\|SILC_SALTM | 96.746 | 461 | 15 | 0 | 1 | 461 | 1 | 461 | 0 | 908 | 100 | BAC0343\|silC\|sp\|Q9ZHD2\|SILC_SALTM |
| 10218_plasmid_1 | silE | *Phytobacter ursingii* | Pu-PT4e | 13 | JEODKL_0224 | BAC0344\|silE\|sp\|Q9Z4N3\|SILE_SALTM | 86.014 | 143 | 20 | 0 | 1 | 143 | 1 | 143 | 3,92E-72 | 248 | 100 | BAC0344\|silE\|sp\|Q9Z4N3\|SILE_SALTM |
| 10218_plasmid_1 | silF | *Phytobacter ursingii* | Pu-PT4e | 13 | JEODKL_0220 | tr\|R4WBT7\|R4WBT7_KLEPN | 97.436 | 117 | 3 | 0 | 1 | 117 | 1 | 117 | 1.37e-82 | 232 | 100 | tr\|R4WBT7\|R4WBT7_KLEPN |
| 10218_plasmid_1 | silP | *Phytobacter ursingii* | Pu-PT4e | 13 | JEODKL_0216 | BAC0346\|silP\|sp\|Q9ZHC7\|SILP_SALTM | 98.403 | 814 | 12 | 1 | 1 | 813 | 11 | 824 | 0 | 1629 | 100 | BAC0346\|silP\|sp\|Q9ZHC7\|SILP_SALTM |
| 10218_plasmid_1 | silR | *Phytobacter ursingii* | Pu-PT4e | 13 | JEODKL_0222 | BAC0347\|silR\|sp\|Q9ZHD3\|SILR_SALTM | 92.982 | 228 | 14 | 2 | 1 | 226 | 1 | 228 | 1,07E-136 | 419 | 100 | BAC0347\|silR\|sp\|Q9ZHD3\|SILR_SALTM |
| 10218_plasmid_1 | silS | *Phytobacter ursingii* | Pu-PT4e | 13 | JEODKL_0223 | BAC0348\|silS\|sp\|Q9ZHD4\|SILS_SALTM | 91.498 | 494 | 38 | 3 | 1 | 490 | 1 | 494 | 0 | 907 | 99 | BAC0348\|silS\|sp\|Q9ZHD4\|SILS_SALTM |
| 10218_chromosome | acrA | *Phytobacter ursingii* | Pu-PT4e | | PGDOGM_05044 | BAC0005\|acrA\|sp\|P0AE06\|ACRA_ECOLI | 84.962 | 399 | 58 | 1 | 1 | 399 | 1 | 397 | 0 | 650 | 100 | BAC0005\|acrA\|sp\|P0AE06\|ACRA_ECOLI |
| 10218_chromosome | acrB | *Phytobacter ursingii* | Pu-PT4e | | PGDOGM_05043 | BAC0006\|acrB\|sp\|P31224\|ACRB_ECOLI | 89.418 | 1049 | 111 | 0 | 1 | 1049 | 1 | 1049 | 0 | 1913 | 100 | BAC0006\|acrB\|sp\|P31224\|ACRB_ECOLI |
| 10218_chromosome | acrD | *Phytobacter ursingii* | Pu-PT4e | | PGDOGM_02134 | BAC0563\|acrD\|tr\|Q8ZN77\|Q8ZN77_SALTY | 90.531 | 1035 | 98 | 0 | 1 | 1035 | 1 | 1035 | 0 | 1940 | 99 | BAC0563\|acrD\|tr\|Q8ZN77\|Q8ZN77_SALTY |
| 10218_chromosome | actP/yjcG | *Phytobacter ursingii* | Pu-PT4e | | PGDOGM_03320 | BAC0564\|actP/yjcG\|sp\|P32705\|ACTP_ECOL | 91.075 | 549 | 49 | 0 | 1 | 549 | 1 | 549 | 0 | 1011 | 100 | BAC0564\|actP/yjcG\|sp\|P32705\|ACTP_ECOLI |
| 10218_chromosome | baeR | *Phytobacter ursingii* | Pu-PT4e | | PGDOGM_00596 | BAC0039\|baeR\|sp\|P69228\|BAER_ECOLI | 93.333 | 240 | 16 | 0 | 1 | 240 | 1 | 240 | 1,82E-151 | 457 | 100 | BAC0039\|baeR\|sp\|P69228\|BAER_ECOLI |
| 10218_chromosome | bcr | *Phytobacter ursingii* | Pu-PT4e | | PGDOGM_02626 | BAC0041\|bcr\|sp\|P28246\|BCR_ECOLI | 86.364 | 396 | 54 | 0 | 1 | 396 | 1 | 396 | 0 | 663 | 99 | BAC0041\|bcr\|sp\|P28246\|BCR_ECOLI |
| 10218_chromosome | bhsA/ycfR/com | *Phytobacter ursingii* | Pu-PT4e | | PGDOGM_01369 | BAC0049\|bhsA/ycfR/comC\|sp\|P0AB40\|BHSA | 81.176 | 85 | 16 | 0 | 1 | 85 | 1 | 85 | 8.06e-48 | 142 | 100 | BAC0049\|bhsA/ycfR/comC\|sp\|P0AB40\|BHSA_ |
| 10218_chromosome | copA | *Phytobacter ursingii* | Pu-PT4e | | PGDOGM_01973 | BAC0725\|copA\|sp\|Q59385\|COPA_ECOLI | 84.892 | 834 | 125 | 1 | 1 | 833 | 1 | 834 | 0 | 1397 | 100 | BAC0725\|copA\|sp\|Q59385\|COPA_ECOLI |
| 10218_chromosome | corA | *Phytobacter ursingii* | Pu-PT4e | | PGDOGM_02876 | BAC0641\|corA\|sp\|P0A2R8\|CORA_SALTY | 95.253 | 316 | 15 | 0 | 1 | 316 | 1 | 316 | 0 | 616 | 100 | BAC0641\|corA\|sp\|P0A2R8\|CORA_SALTY |
| 10218_chromosome | corC | *Phytobacter ursingii* | Pu-PT4e | | PGDOGM_01216 | BAC0088\|corC\|sp\|P0A2L3\|CORC_SALTY | 94.178 | 292 | 16 | 1 | 1 | 291 | 1 | 292 | 0 | 529 | 100 | BAC0088\|corC\|sp\|P0A2L3\|CORC_SALTY |
| 10218_chromosome | corD | *Phytobacter ursingii* | Pu-PT4e | | PGDOGM_04192 | BAC0644\|corD\|sp\|Q56017\|APAG_SALTY | 85.6 | 125 | 18 | 0 | 1 | 125 | 1 | 125 | 1,25E-61 | 221 | 100 | BAC0644\|corD\|sp\|Q56017\|APAG_SALTY |
| 10218_chromosome | cpxA | *Phytobacter ursingii* | Pu-PT4e | | PGDOGM_03493 | BAC0532\|cpxA\|tr\|C4WZK5\|C4WZK5_KLEPN | 94.092 | 457 | 27 | 0 | 1 | 457 | 1 | 457 | 0 | 817 | 100 | BAC0532\|cpxA\|tr\|C4WZK5\|C4WZK5_KLEPN |
| 10218_chromosome | cpxR | *Phytobacter ursingii* | Pu-PT4e | | PGDOGM_03492 | BAC0533\|cpxR\|tr\|C4WZK6\|C4WZK6_KLEPN | 96.121 | 232 | 9 | 0 | 1 | 232 | 1 | 232 | 4.62e-155 | 425 | 100 | BAC0533\|cpxR\|tr\|C4WZK6\|C4WZK6_KLEPN |
| 10218_chromosome | cueR/ybbI | *Phytobacter ursingii* | Pu-PT4e | | PGDOGM_01972 | BAC0105\|cueR/ybbI\|sp\|P0A9G4\|CUER_ECO | 85.075 | 134 | 20 | 0 | 1 | 134 | 1 | 134 | 9,91E-72 | 244 | 96 | BAC0105\|cueR/ybbI\|sp\|P0A9G4\|CUER_ECOL |
| 10218_chromosome | cutE/lnt | *Phytobacter ursingii* | Pu-PT4e | | PGDOGM_01217 | BAC0115\|cutE/lnt\|sp\|P23930\|LNT_ECOLI | 83.953 | 511 | 82 | 0 | 1 | 511 | 1 | 511 | 0 | 886 | 99 | BAC0115\|cutE/lnt\|sp\|P23930\|LNT_ECOLI |
| 10218_chromosome | dsbA | *Phytobacter ursingii* | Pu-PT4e | | PGDOGM_03558 | BAC0136\|dsbA\|sp\|P0AEG4\|DSBA_ECOLI | 81.25 | 208 | 38 | 1 | 1 | 207 | 1 | 208 | 5.45e-131 | 362 | 100 | BAC0136\|dsbA\|sp\|P0AEG4\|DSBA_ECOLI |
| 10218_chromosome | dsbB | *Phytobacter ursingii* | Pu-PT4e | | PGDOGM_04575 | BAC0137\|dsbB\|sp\|P0A6M2\|DSBB_ECOLI | 81.818 | 176 | 32 | 0 | 1 | 176 | 1 | 176 | 2.84e-111 | 310 | 100 | BAC0137\|dsbB\|sp\|P0A6M2\|DSBB_ECOLI |
| 10218_chromosome | dsbC | *Phytobacter ursingii* | Pu-PT4e | | PGDOGM_01691 | BAC0138\|dsbC\|sp\|P0AEG6\|DSBC_ECOLI | 81.435 | 237 | 43 | 1 | 1 | 237 | 1 | 236 | 4,50E-134 | 413 | 100 | BAC0138\|dsbC\|sp\|P0AEG6\|DSBC_ECOLI |
| 10218_chromosome | emmdR | *Phytobacter ursingii* | Pu-PT4e | | PGDOGM_05154 | BAC0146\|emmdR\|tr\|D5CJ69\|D5CJ69_ENTC | 89.542 | 459 | 48 | 0 | 1 | 459 | 1 | 459 | 0 | 825 | 99 | BAC0146\|emmdR\|tr\|D5CJ69\|D5CJ69_ENTCC |
| 10218_chromosome | emrA | *Phytobacter ursingii* | Pu-PT4e | | PGDOGM_04779 | BAC0147\|emrA\|sp\|P27303\|EMRA_ECOLI | 83.077 | 390 | 66 | 0 | 1 | 390 | 1 | 390 | 0 | 660 | 100 | BAC0147\|emrA\|sp\|P27303\|EMRA_ECOLI |
| 10218_chromosome | emrB | *Phytobacter ursingii* | Pu-PT4e | | PGDOGM_04780 | BAC0148\|emrB\|sp\|P0AEJ0\|EMRB_ECOLI | 93.426 | 502 | 33 | 0 | 1 | 502 | 1 | 502 | 0 | 937 | 98 | BAC0148\|emrB\|sp\|P0AEJ0\|EMRB_ECOLI |
| 10218_chromosome | emrD | *Phytobacter ursingii* | Pu-PT4e | | PGDOGM_03249 | BAC0149\|emrD\|sp\|P31442\|EMRD_ECOLI | 82.234 | 394 | 69 | 1 | 1 | 394 | 1 | 393 | 0 | 569 | 95 | BAC0149\|emrD\|sp\|P31442\|EMRD_ECOLI |
| 10218_chromosome | emrR | *Phytobacter ursingii* | Pu-PT4e | | PGDOGM_04778 | BAC0559\|emrR\|sp\|P0ACR9\|MPRA_ECOLI | 90.857 | 175 | 16 | 0 | 1 | 175 | 1 | 175 | 4.55e-121 | 334 | 99 | BAC0559\|emrR\|sp\|P0ACR9\|MPRA_ECOLI |
| 10218_chromosome | fabI | *Phytobacter ursingii* | Pu-PT4e | | PGDOGM_00769 | BAC0156\|fabI\|sp\|P0AEK4\|FABI_ECOLI | 93.893 | 262 | 16 | 0 | 1 | 262 | 1 | 262 | 0 | 510 | 100 | BAC0156\|fabI\|sp\|P0AEK4\|FABI_ECOLI |
| 10218_chromosome | fieF/yiip | *Phytobacter ursingii* | Pu-PT4e | | PGDOGM_03490 | BAC0167\|fieF/yiip\|sp\|P69380\|FIEF_ECOLI | 87.671 | 292 | 36 | 0 | 1 | 292 | 1 | 292 | 0 | 516 | 99 | BAC0167\|fieF/yiip\|sp\|P69380\|FIEF_ECOLI |
| 10218_chromosome | glpF | *Phytobacter ursingii* | Pu-PT4e | | PGDOGM_03477 | BAC0181\|glpF\|sp\|P0AER0\|GLPF_ECOLI | 89.362 | 282 | 29 | 1 | 1 | 282 | 1 | 281 | 0 | 515 | 100 | BAC0181\|glpF\|sp\|P0AER0\|GLPF_ECOLI |
| 10218_chromosome | glpF | *Phytobacter ursingii* | Pu-PT4e | | PGDOGM_03564 | BAC0181\|glpF\|sp\|P0AER0\|GLPF_ECOLI | 92.308 | 78 | 6 | 0 | 1 | 78 | 1 | 78 | 2,22E-31 | 147 | 96 | BAC0181\|glpF\|sp\|P0AER0\|GLPF_ECOLI |
| 10218_chromosome | ibpA | *Phytobacter ursingii* | Pu-PT4e | | PGDOGM_04495 | BAC0194\|ibpA\|sp\|P0C054\|IBPA_ECOLI | 94.161 | 137 | 8 | 0 | 1 | 137 | 1 | 137 | 1.9e-95 | 266 | 100 | BAC0194\|ibpA\|sp\|P0C054\|IBPA_ECOLI |
| 10218_chromosome | ibpB | *Phytobacter ursingii* | Pu-PT4e | | PGDOGM_04496 | BAC0195\|ibpB\|sp\|P0C058\|IBPB_ECOLI | 80.986 | 142 | 27 | 0 | 1 | 142 | 1 | 142 | 5,01E-70 | 243 | 100 | BAC0195\|ibpB\|sp\|P0C058\|IBPB_ECOLI |
| 10218_chromosome | iclR | *Phytobacter ursingii* | Pu-PT4e | | PGDOGM_04138 | BAC0196\|iclR\|sp\|P16528\|ICLR_ECOLI | 87.226 | 274 | 35 | 0 | 1 | 274 | 1 | 274 | 0 | 495 | 99 | BAC0196\|iclR\|sp\|P16528\|ICLR_ECOLI |
| 10218_chromosome | kexD | *Phytobacter ursingii* | Pu-PT4e | | PGDOGM_03073 | BAC0492\|kexD\|tr\|A6TA71\|A6TA71_KLEP7 | 87.326 | 789 | 100 | 0 | 1 | 789 | 1 | 789 | 0 | 1429 | 100 | BAC0492\|kexD\|tr\|A6TA71\|A6TA71_KLEP7 |
| 10218_chromosome | kexD | *Phytobacter ursingii* | Pu-PT4e | | PGDOGM_03074 | BAC0492\|kexD\|tr\|A6TA71\|A6TA71_KLEP7 | 82.996 | 247 | 42 | 0 | 1 | 247 | 791 | 1037 | 8,58E-123 | 408 | 99 | BAC0492\|kexD\|tr\|A6TA71\|A6TA71_KLEP7 |
| 10218_chromosome | kpnE | *Phytobacter ursingii* | Pu-PT4e | | PGDOGM_00669 | BAC0476\|kpnE\|tr\|C4X7Z3\|C4X7Z3_KLEPN | 80 | 120 | 24 | 0 | 1 | 120 | 1 | 120 | 4.06e-64 | 186 | 100 | BAC0476\|kpnE\|tr\|C4X7Z3\|C4X7Z3_KLEPN |
| 10218_chromosome | kpnF | *Phytobacter ursingii* | Pu-PT4e | | PGDOGM_00670 | BAC0477\|kpnF\|tr\|C4X7Z4\|C4X7Z4_KLEPN | 82.569 | 109 | 19 | 0 | 1 | 109 | 1 | 109 | 3.55e-61 | 177 | 100 | BAC0477\|kpnF\|tr\|C4X7Z4\|C4X7Z4_KLEPN |
| 10218_chromosome | kpnO | *Phytobacter ursingii* | Pu-PT4e | | PGDOGM_02643 | BAC0529\|kpnO\|tr\|C4XBC3\|C4XBC3_KLEPN | 81.067 | 375 | 59 | 3 | 1 | 373 | 1 | 365 | 0 | 602 | 100 | BAC0529\|kpnO\|tr\|C4XBC3\|C4XBC3_KLEPN |
| 10218_chromosome | marA | *Phytobacter ursingii* | Pu-PT4e | | PGDOGM_00126 | BAC0560\|marA\|sp\|P0ACH5\|MARA_ECOLI | 92.126 | 127 | 10 | 0 | 1 | 127 | 1 | 127 | 2,63E-71 | 245 | 100 | BAC0560\|marA\|sp\|P0ACH5\|MARA_ECOLI |
| 10218_chromosome | marR | *Phytobacter ursingii* | Pu-PT4e | | PGDOGM_00127 | BAC0561\|marR\|sp\|P27245\|MARR_ECOLI | 87.5 | 144 | 18 | 0 | 11 | 154 | 1 | 144 | 5,68E-79 | 266 | 94 | BAC0561\|marR\|sp\|P27245\|MARR_ECOLI |
| 10218_chromosome | mdfA/cmr | *Phytobacter ursingii* | Pu-PT4e | | PGDOGM_01759 | BAC0208\|mdfA/cmr\|sp\|P0AEY8\|MDFA_ECO | 86.308 | 409 | 56 | 0 | 1 | 409 | 1 | 409 | 0 | 713 | 99 | BAC0208\|mdfA/cmr\|sp\|P0AEY8\|MDFA_ECOL |
| 10218_chromosome | mdtB/yegN | *Phytobacter ursingii* | Pu-PT4e | | PGDOGM_00592 | BAC0211\|mdtB/yegN\|sp\|P76398\|MDTB_ECO | 89.904 | 1040 | 105 | 0 | 1 | 1040 | 1 | 1040 | 0 | 1832 | 100 | BAC0211\|mdtB/yegN\|sp\|P76398\|MDTB_ECOL |
| 10218_chromosome | mdtC/yegO | *Phytobacter ursingii* | Pu-PT4e | | PGDOGM_00593 | BAC0212\|mdtC/yegO\|sp\|P76399\|MDTC_EC | 89.951 | 1025 | 103 | 0 | 1 | 1025 | 1 | 1025 | 0 | 1828 | 100 | BAC0212\|mdtC/yegO\|sp\|P76399\|MDTC_ECO |
| 10218_chromosome | mdtG/yceE | *Phytobacter ursingii* | Pu-PT4e | | PGDOGM_01307 | BAC0215\|mdtG/yceE\|sp\|P25744\|MDTG_EC | 84.328 | 402 | 60 | 1 | 2 | 403 | 5 | 403 | 0 | 660 | 98 | BAC0215\|mdtG/yceE\|sp\|P25744\|MDTG_ECO |
| 10218_chromosome | mdtK/ydhE | *Phytobacter ursingii* | Pu-PT4e | | PGDOGM_03439 | BAC0218\|mdtK/ydhE\|sp\|P37340\|MDTK_ECO | 88.84 | 457 | 51 | 0 | 1 | 457 | 1 | 457 | 0 | 810 | 100 | BAC0218\|mdtK/ydhE\|sp\|P37340\|MDTK_ECOL |
| 10218_chromosome | mgtA | *Phytobacter ursingii* | Pu-PT4e | | PGDOGM_04376 | BAC0087\|mgtA\|sp\|P0ABB8\|ATMA_ECOLI | 85.683 | 901 | 126 | 1 | 1 | 901 | 1 | 898 | 0 | 1607 | 100 | BAC0087\|mgtA\|sp\|P0ABB8\|ATMA_ECOLI |
| 10218_chromosome | mntH/yfeP | *Phytobacter ursingii* | Pu-PT4e | | PGDOGM_00354 | BAC0251\|mntH/yfeP\|sp\|P0A769\|MNTH_ECO | 89.563 | 412 | 43 | 0 | 1 | 412 | 1 | 412 | 0 | 728 | 100 | BAC0251\|mntH/yfeP\|sp\|P0A769\|MNTH_ECOL |
| 10218_chromosome | mntP/yebN | *Phytobacter ursingii* | Pu-PT4e | | PGDOGM_00525 | BAC0252\|mntP/yebN\|sp\|P76264\|MNTP_ECO | 84.409 | 186 | 29 | 0 | 1 | 186 | 1 | 186 | 3,61E-100 | 323 | 99 | BAC0252\|mntP/yebN\|sp\|P76264\|MNTP_ECO |
| 10218_chromosome | mntR | *Phytobacter ursingii* | Pu-PT4e | | PGDOGM_01004 | BAC0253\|mntR\|sp\|P0A9F1\|MNTR_ECOLI | 88.235 | 153 | 17 | 1 | 1 | 152 | 1 | 153 | 2.04e-93 | 263 | 97 | BAC0253\|mntR\|sp\|P0A9F1\|MNTR_ECOLI |
| 10218_chromosome | modA | *Phytobacter ursingii* | Pu-PT4e | | PGDOGM_04516 | BAC0609\|modA\|sp\|P37329\|MODA_ECOLI | 84.314 | 255 | 40 | 0 | 1 | 255 | 1 | 255 | 2,11E-145 | 443 | 99 | BAC0609\|modA\|sp\|P37329\|MODA_ECOLI |

| | | | | | | | | | | | | | | | | | | |
|---|---|---|---|---|---|---|---|---|---|---|---|---|---|---|---|---|---|---|
| 10218_chromosome | modB | *Phytobacter ursingii* | Pu-PT4e | | PGDOGM_04515 | BAC0610\|modB\|sp\|P0AF01\|MODB_ECOLI | 92.576 | 229 | 17 | 0 | 1 | 229 | 1 | 229 | 1,09E-125 | 391 | 100 | BAC0610\|modB\|sp\|P0AF01\|MODB_ECOLI |
| 10218_chromosome | modC | *Phytobacter ursingii* | Pu-PT4e | | PGDOGM_04514 | BAC0611\|modC\|sp\|P09833\|MODC_ECOLI | 86.648 | 352 | 47 | 0 | 1 | 352 | 1 | 352 | 0 | 590 | 100 | BAC0611\|modC\|sp\|P09833\|MODC_ECOLI |
| 10218_chromosome | ncrA | *Phytobacter ursingii* | Pu-PT4e | | PGDOGM_00749 | BAC0698\|ncrA\|tr\|Q1KLR2\|Q1KLR2_SERMA | 82.407 | 432 | 76 | 0 | 1 | 432 | 1 | 432 | 0 | 718 | 100 | BAC0698\|ncrA\|tr\|Q1KLR2\|Q1KLR2_SERMA |
| 10218_chromosome | ncrC | *Phytobacter ursingii* | Pu-PT4e | | PGDOGM_00751 | BAC0265\|ncrC\|tr\|D5CKG5\|D5CKG5_ENTCC | 86.649 | 382 | 43 | 2 | 1 | 382 | 1 | 374 | 0 | 683 | 99 | BAC0265\|ncrC\|tr\|D5CKG5\|D5CKG5_ENTCC |
| 10218_chromosome | nfsA | *Phytobacter ursingii* | Pu-PT4e | | PGDOGM_01746 | BAC0540\|nfsA\|sp\|P17117\|NFSA_ECOLI | 82.083 | 240 | 43 | 0 | 1 | 240 | 1 | 240 | 1,55E-129 | 402 | 100 | BAC0540\|nfsA\|sp\|P17117\|NFSA_ECOLI |
| 10218_chromosome | nikA | *Phytobacter ursingii* | Pu-PT4e | | PGDOGM_03375 | BAC0270\|nikA\|sp\|P33590\|NIKA_ECOLI | 81.071 | 523 | 99 | 0 | 1 | 523 | 2 | 524 | 0 | 896 | 100 | BAC0270\|nikA\|sp\|P33590\|NIKA_ECOLI |
| 10218_chromosome | nikB | *Phytobacter ursingii* | Pu-PT4e | | PGDOGM_03376 | BAC0271\|nikB\|sp\|P33591\|NIKB_ECOLI | 83.758 | 314 | 51 | 0 | 1 | 314 | 1 | 314 | 0 | 548 | 100 | BAC0271\|nikB\|sp\|P33591\|NIKB_ECOLI |
| 10218_chromosome | nikC | *Phytobacter ursingii* | Pu-PT4e | | PGDOGM_03377 | BAC0272\|nikC\|sp\|P0AFA9\|NIKC_ECOLI | 84.477 | 277 | 43 | 0 | 1 | 277 | 1 | 277 | 2,11E-146 | 447 | 100 | BAC0272\|nikC\|sp\|P0AFA9\|NIKC_ECOLI |
| 10218_chromosome | nikR | *Phytobacter ursingii* | Pu-PT4e | | PGDOGM_03380 | BAC0275\|nikR\|sp\|P0A6Z6\|NIKR_ECOLI | 84.848 | 132 | 20 | 0 | 1 | 132 | 1 | 132 | 1,48E-54 | 204 | 89 | BAC0275\|nikR\|sp\|P0A6Z6\|NIKR_ECOLI |
| 10218_chromosome | nirB | *Phytobacter ursingii* | Pu-PT4e | | PGDOGM_00750 | BAC0277\|nirB\|tr\|Q6RUG2\|Q6RUG2_KLEOX | 85.393 | 89 | 13 | 0 | 1 | 89 | 1 | 89 | 6,43E-39 | 158 | 100 | BAC0277\|nirB\|tr\|Q6RUG2\|Q6RUG2_KLEOX |
| 10218_chromosome | ostA/lptD | *Phytobacter ursingii* | Pu-PT4e | | PGDOGM_04188 | BAC0296\|ostA/lptD\|sp\|P31554\|LPTD_ECOLI | 82.015 | 784 | 137 | 3 | 9 | 788 | 1 | 784 | 0 | 1363 | 99 | BAC0296\|ostA/lptD\|sp\|P31554\|LPTD_ECOLI |
| 10218_chromosome | oxyRkp | *Phytobacter ursingii* | Pu-PT4e | | PGDOGM_03446 | BAC0536\|oxyRkp\|tr\|C4WZN6\|C4WZN6_KLE | 97.705 | 305 | 7 | 0 | 1 | 305 | 1 | 305 | 0 | 611 | 100 | BAC0536\|oxyRkp\|tr\|C4WZN6\|C4WZN6_KLEP |
| 10218_chromosome | phoB | *Phytobacter ursingii* | Pu-PT4e | | PGDOGM_04668 | BAC0530\|phoB\|tr\|C4X6T6\|C4X6T6_KLEPN | 90.541 | 222 | 21 | 0 | 1 | 222 | 15 | 236 | 3,08E-135 | 415 | 99 | BAC0530\|phoB\|tr\|C4X6T6\|C4X6T6_KLEPN |
| 10218_chromosome | phoR | *Phytobacter ursingii* | Pu-PT4e | | PGDOGM_04667 | BAC0531\|phoR\|tr\|C4X6T5\|C4X6T5_KLEPN | 81.172 | 478 | 89 | 1 | 1 | 477 | 5 | 482 | 0 | 823 | 99 | BAC0531\|phoR\|tr\|C4X6T5\|C4X6T5_KLEPN |
| 10218_chromosome | pitA | *Phytobacter ursingii* | Pu-PT4e | | PGDOGM_00383 | BAC0312\|pitA\|sp\|P0AFJ7\|PITA_ECOLI | 85.772 | 499 | 70 | 1 | 1 | 498 | 1 | 499 | 0 | 848 | 100 | BAC0312\|pitA\|sp\|P0AFJ7\|PITA_ECOLI |
| 10218_chromosome | pstA | *Phytobacter ursingii* | Pu-PT4e | | PGDOGM_04465 | BAC0315\|pstA\|sp\|P07654\|PSTA_ECOLI | 91.186 | 295 | 26 | 0 | 1 | 295 | 1 | 295 | 0 | 541 | 100 | BAC0315\|pstA\|sp\|P07654\|PSTA_ECOLI |
| 10218_chromosome | pstB | *Phytobacter ursingii* | Pu-PT4e | | PGDOGM_04466 | BAC0316\|pstB\|sp\|P0AAH0\|PSTB_ECOLI | 97.276 | 257 | 7 | 0 | 1 | 257 | 1 | 257 | 0 | 526 | 100 | BAC0316\|pstB\|sp\|P0AAH0\|PSTB_ECOLI |
| 10218_chromosome | pstC | *Phytobacter ursingii* | Pu-PT4e | | PGDOGM_04464 | BAC0317\|pstC\|sp\|P0AGH8\|PSTC_ECOLI | 94.671 | 319 | 17 | 0 | 1 | 319 | 1 | 319 | 0 | 593 | 100 | BAC0317\|pstC\|sp\|P0AGH8\|PSTC_ECOLI |
| 10218_chromosome | pstS | *Phytobacter ursingii* | Pu-PT4e | | PGDOGM_04463 | BAC0318\|pstS\|sp\|P0AG82\|PSTS_ECOLI | 87.861 | 346 | 42 | 0 | 1 | 346 | 1 | 346 | 0 | 602 | 100 | BAC0318\|pstS\|sp\|P0AG82\|PSTS_ECOLI |
| 10218_chromosome | rcnR/yohL | *Phytobacter ursingii* | Pu-PT4e | | PGDOGM_03131 | BAC0332\|rcnR/yohL\|sp\|P64530\|RCNR_ECO | 87.778 | 90 | 11 | 0 | 1 | 90 | 1 | 90 | 2,35E-39 | 161 | 100 | BAC0332\|rcnR/yohL\|sp\|P64530\|RCNR_ECOL |
| 10218_chromosome | robA | *Phytobacter ursingii* | Pu-PT4e | | PGDOGM_04251 | BAC0334\|robA\|sp\|P0ACI0\|ROB_ECOLI | 82.007 | 289 | 52 | 0 | 1 | 289 | 1 | 289 | 0 | 498 | 100 | BAC0334\|robA\|sp\|P0ACI0\|ROB_ECOLI |
| 10218_chromosome | rpoS | *Phytobacter ursingii* | Pu-PT4e | | PGDOGM_03825 | BAC0335\|rpoS\|sp\|P35540\|RPOS_SHIFL | 98.788 | 330 | 4 | 0 | 1 | 330 | 1 | 330 | 0 | 652 | 100 | BAC0335\|rpoS\|sp\|P35540\|RPOS_SHIFL |
| 10218_chromosome | smdA | *Phytobacter ursingii* | Pu-PT4e | | PGDOGM_05010 | BAC0353\|smdA\|tr\|A7VN01\|A7VN01_SERMA | 81.431 | 587 | 109 | 0 | 1 | 587 | 1 | 587 | 0 | 954 | 100 | BAC0353\|smdA\|tr\|A7VN01\|A7VN01_SERMA |
| 10218_chromosome | sodA | *Phytobacter ursingii* | Pu-PT4e | | PGDOGM_03497 | BAC0368\|sodA\|sp\|P00448\|SODM_ECOLI | 97.087 | 206 | 6 | 0 | 1 | 206 | 1 | 206 | 1,32E-136 | 417 | 100 | BAC0368\|sodA\|sp\|P00448\|SODM_ECOLI |
| 10218_chromosome | sodB | *Phytobacter ursingii* | Pu-PT4e | | PGDOGM_03004 | BAC0707\|sodB\|sp\|P0AGD3\|SODF_ECOLI | 90.674 | 193 | 18 | 0 | 1 | 193 | 1 | 193 | 4.61e-133 | 366 | 100 | BAC0707\|sodB\|sp\|P0AGD3\|SODF_ECOLI |
| 10218_chromosome | soxR | *Phytobacter ursingii* | Pu-PT4e | | PGDOGM_03329 | BAC0370\|soxR\|sp\|P0ACS2\|SOXR_ECOLI | 90.132 | 152 | 15 | 0 | 1 | 152 | 1 | 152 | 3.24e-102 | 285 | 100 | BAC0370\|soxR\|sp\|P0ACS2\|SOXR_ECOLI |
| 10218_chromosome | soxS | *Phytobacter ursingii* | Pu-PT4e | | PGDOGM_03330 | BAC0371\|soxS\|sp\|P0A9E2\|SOXS_ECOLI | 90.476 | 105 | 10 | 0 | 1 | 105 | 1 | 105 | 4.9e-69 | 197 | 98 | BAC0371\|soxS\|sp\|P0A9E2\|SOXS_ECOLI |
| 10218_chromosome | sugE | *Phytobacter ursingii* | Pu-PT4e | | PGDOGM_02265 | BAC0378\|sugE\|sp\|P69937\|SUGE_ECOLI | 87.5 | 104 | 13 | 0 | 1 | 104 | 1 | 104 | 2.53e-59 | 172 | 99 | BAC0378\|sugE\|sp\|P69937\|SUGE_ECOLI |
| 10218_chromosome | tolC | *Phytobacter ursingii* | Pu-PT4e | | PGDOGM_01654 | BAC0393\|tolC\|sp\|P02930\|TOLC_ECOLI | 86.777 | 484 | 60 | 2 | 1 | 480 | 1 | 484 | 0 | 823 | 99 | BAC0393\|tolC\|sp\|P02930\|TOLC_ECOLI |
| 10218_chromosome | ychH | *Phytobacter ursingii* | Pu-PT4e | | PGDOGM_00483 | BAC0434\|ychH\|sp\|P0AB49\|YCHH_ECOLI | 86.957 | 92 | 11 | 1 | 1 | 91 | 1 | 92 | 1,89E-30 | 139 | 100 | BAC0434\|ychH\|sp\|P0AB49\|YCHH_ECOLI |
| 10218_chromosome | yieF | *Phytobacter ursingii* | Pu-PT4e | | PGDOGM_04472 | BAC0541\|yieF\|sp\|P0AGE6\|YIEF_ECOLI | 83.422 | 187 | 31 | 0 | 1 | 187 | 1 | 187 | 8,88E-103 | 327 | 99 | BAC0541\|yieF\|sp\|P0AGE6\|YIEF_ECOLI |
| 10218_chromosome | zntR/yhdM | *Phytobacter ursingii* | Pu-PT4e | | PGDOGM_01592 | BAC0462\|zntR/yhdM\|sp\|P0ACS5\|ZNTR_ECO | 86.429 | 140 | 19 | 0 | 1 | 140 | 1 | 140 | 8.27e-91 | 255 | 99 | BAC0462\|zntR/yhdM\|sp\|P0ACS5\|ZNTR_ECO |
| 10218_chromosome | znuB/yebI | *Phytobacter ursingii* | Pu-PT4e | | PGDOGM_00957 | BAC0464\|znuB/yebI\|sp\|P39832\|ZNUB_ECOL | 92.337 | 261 | 20 | 0 | 1 | 261 | 1 | 261 | 7,69E-158 | 475 | 100 | BAC0464\|znuB/yebI\|sp\|P39832\|ZNUB_ECOLI |
| 10218_chromosome | znuC/yebM | *Phytobacter ursingii* | Pu-PT4e | | PGDOGM_00958 | BAC0465\|znuC/yebM\|sp\|P0A9X1\|ZNUC_EC | 88 | 250 | 30 | 0 | 1 | 250 | 1 | 250 | 6,78E-149 | 449 | 99 | BAC0465\|znuC/yebM\|sp\|P0A9X1\|ZNUC_ECO |
| 10218_chromosome | zraR/hydH | *Phytobacter ursingii* | Pu-PT4e | | PGDOGM_00156 | BAC0467\|zraR/hydH\|sp\|P14375\|ZRAR_ECO | 82.432 | 444 | 74 | 2 | 1 | 443 | 1 | 441 | 0 | 736 | 100 | BAC0467\|zraR/hydH\|sp\|P14375\|ZRAR_ECOL |
| 10218_chromosome | zupT/ygiE | *Phytobacter ursingii* | Pu-PT4e | | PGDOGM_01650 | BAC0469\|zupT/ygiE\|sp\|P0A8H3\|ZUPT_ECO | 88.803 | 259 | 27 | 1 | 1 | 259 | 1 | 257 | 1,59E-140 | 431 | 100 | BAC0469\|zupT/ygiE\|sp\|P0A8H3\|ZUPT_ECOL |
| 10218_chromosome | zur/yjbK | *Phytobacter ursingii* | Pu-PT4e | | PGDOGM_03347 | BAC0470\|zur/yjbK\|sp\|P0AC51\|ZUR_ECOLI | 88.304 | 171 | 20 | 0 | 1 | 171 | 1 | 171 | 1.9e-114 | 317 | 100 | BAC0470\|zur/yjbK\|sp\|P0AC51\|ZUR_ECOLI |
| 10280_plasmid_2 | merA | *Phytobacter diazotrophicus* | Pd-PT1 | 1 | ANEGKK_0059 | sp\|P94702\|MERA_ENTAG | 99.465 | 561 | 3 | 0 | 1 | 561 | 1 | 561 | 0 | 1131 | 100 | sp\|P94702\|MERA_ENTAG |
| 10280_plasmid_2 | merC | *Phytobacter diazotrophicus* | Pd-PT1 | 1 | ANEGKK_0060 | BAC0664\|merC\|tr\|O66048\|O66048_PSEST | 80.142 | 141 | 28 | 0 | 1 | 141 | 1 | 141 | 2,01E-63 | 226 | 100 | BAC0664\|merC\|tr\|O66048\|O66048_PSEST |
| 10280_plasmid_2 | merD | *Phytobacter diazotrophicus* | Pd-PT1 | 1 | ANEGKK_0058 | sp\|P0A2Q7\|MERD_ENTAG | 100 | 121 | 0 | 0 | 1 | 121 | 1 | 121 | 1.72e-83 | 235 | 100 | sp\|P0A2Q7\|MERD_ENTAG |
| 10280_plasmid_2 | merE | *Phytobacter diazotrophicus* | Pd-PT1 | 1 | ANEGKK_0057 | BAC0672\|merE\|tr\|Q79BE4\|Q79BE4_PSEST | 96.154 | 78 | 3 | 0 | 1 | 78 | 1 | 78 | 2,00E-51 | 150 | 100 | BAC0672\|merE\|tr\|Q79BE4\|Q79BE4_PSEST |
| 10280_plasmid_2 | merP | *Phytobacter diazotrophicus* | Pd-PT1 | 1 | ANEGKK_0061 | sp\|P0A218\|MERP_ENTCL | 100 | 91 | 0 | 0 | 1 | 91 | 1 | 91 | 9,90E-49 | 182 | 100 | sp\|P0A218\|MERP_ENTCL |
| 10280_plasmid_2 | merR | *Phytobacter diazotrophicus* | Pd-PT1 | 1 | ANEGKK_0063 | BAC0689\|merR\|tr\|Q934S8\|Q934S8_THIFE | 88.742 | 151 | 17 | 0 | 1 | 151 | 1 | 151 | 1.76e-98 | 275 | 100 | BAC0689\|merR\|tr\|Q934S8\|Q934S8_THIFE |
| 10280_plasmid_2 | merT | *Phytobacter diazotrophicus* | Pd-PT1 | 1 | ANEGKK_0062 | sp\|P94700\|MERT_ENTAG | 100 | 120 | 0 | 0 | 2 | 121 | 7 | 126 | 2.75e-84 | 237 | 99 | sp\|P94700\|MERT_ENTAG |
| 10280_chromosome | acrA | *Phytobacter diazotrophicus* | Pd-PT1 | | BPCHHC_04350 | BAC0005\|acrA\|sp\|P0AE06\|ACRA_ECOLI | 84.171 | 398 | 62 | 1 | 1 | 398 | 1 | 397 | 0 | 642 | 100 | BAC0005\|acrA\|sp\|P0AE06\|ACRA_ECOLI |
| 10280_chromosome | acrB | *Phytobacter diazotrophicus* | Pd-PT1 | | BPCHHC_04351 | BAC0006\|acrB\|sp\|P31224\|ACRB_ECOLI | 89.228 | 1049 | 113 | 0 | 1 | 1049 | 1 | 1049 | 0 | 1907 | 100 | BAC0006\|acrB\|sp\|P31224\|ACRB_ECOLI |
| 10280_chromosome | acrD | *Phytobacter diazotrophicus* | Pd-PT1 | | BPCHHC_02958 | BAC0563\|acrD\|tr\|Q8ZN77\|Q8ZN77_SALTY | 90.725 | 1035 | 96 | 0 | 1 | 1035 | 1 | 1035 | 0 | 1945 | 99 | BAC0563\|acrD\|tr\|Q8ZN77\|Q8ZN77_SALTY |
| 10280_chromosome | actP/yjcG | *Phytobacter diazotrophicus* | Pd-PT1 | | BPCHHC_04093 | BAC0564\|actP/yjcG\|sp\|P32705\|ACTP_ECOL | 90.71 | 549 | 51 | 0 | 1 | 549 | 1 | 549 | 0 | 1009 | 100 | BAC0564\|actP/yjcG\|sp\|P32705\|ACTP_ECOLI |
| 10280_chromosome | arsB | *Phytobacter diazotrophicus* | Pd-PT1 | | BPCHHC_03322 | BAC0577\|arsB\|sp\|P74985\|ARSB_YEREN | 90.443 | 429 | 41 | 0 | 1 | 429 | 1 | 429 | 0 | 769 | 100 | BAC0577\|arsB\|sp\|P74985\|ARSB_YEREN |
| 10280_chromosome | arsC | *Phytobacter diazotrophicus* | Pd-PT1 | | BPCHHC_03323 | BAC0584\|arsC\|sp\|O50595\|ARSC_ACIMA | 83.688 | 141 | 23 | 0 | 1 | 141 | 1 | 141 | 3,01E-75 | 256 | 100 | BAC0584\|arsC\|sp\|O50595\|ARSC_ACIMA |
| 10280_chromosome | arsC | *Phytobacter diazotrophicus* | Pd-PT1 | | BPCHHC_05329 | BAC0584\|arsC\|sp\|O50595\|ARSC_ACIMA | 92.199 | 141 | 11 | 0 | 1 | 141 | 1 | 141 | 3,26E-80 | 269 | 100 | BAC0584\|arsC\|sp\|O50595\|ARSC_ACIMA |
| 10280_chromosome | arsH | *Phytobacter diazotrophicus* | Pd-PT1 | | BPCHHC_03320 | BAC0034\|arsH\|tr\|E8PS81\|E8PS81_YERPE | 92.241 | 232 | 18 | 0 | 1 | 232 | 1 | 232 | 7,10E-150 | 450 | 100 | BAC0034\|arsH\|tr\|E8PS81\|E8PS81_YERPE |
| 10280_chromosome | arsR | *Phytobacter diazotrophicus* | Pd-PT1 | | BPCHHC_03321 | BAC0588\|arsR\|tr\|P74986\|P74986_YEREN | 82.178 | 101 | 17 | 1 | 1 | 100 | 1 | 101 | 9.43e-59 | 172 | 94 | BAC0588\|arsR\|tr\|P74986\|P74986_YEREN |
| 10280_chromosome | baeR | *Phytobacter diazotrophicus* | Pd-PT1 | | BPCHHC_02045 | BAC0039\|baeR\|sp\|P69228\|BAER_ECOLI | 93.75 | 240 | 15 | 0 | 1 | 240 | 1 | 240 | 7,63E-154 | 461 | 100 | BAC0039\|baeR\|sp\|P69228\|BAER_ECOLI |
| 10280_chromosome | bcr | *Phytobacter diazotrophicus* | Pd-PT1 | | BPCHHC_03816 | BAC0041\|bcr\|sp\|P28246\|BCR_ECOLI | 85.859 | 396 | 56 | 0 | 1 | 396 | 1 | 396 | 0 | 662 | 99 | BAC0041\|bcr\|sp\|P28246\|BCR_ECOLI |
| 10280_chromosome | bhsA/ycfR/com | *Phytobacter diazotrophicus* | Pd-PT1 | | BPCHHC_00462 | BAC0049\|bhsA/ycfR/comC\|sp\|P0AB40\|BHSA | 81.176 | 85 | 16 | 0 | 1 | 85 | 1 | 85 | 2,21E-31 | 141 | 100 | BAC0049\|bhsA/ycfR/comC\|sp\|P0AB40\|BHSA_ |
| 10280_chromosome | copA | *Phytobacter diazotrophicus* | Pd-PT1 | | BPCHHC_02625 | BAC0725\|copA\|sp\|Q59385\|COPA_ECOLI | 85.252 | 834 | 122 | 1 | 1 | 833 | 1 | 834 | 0 | 1394 | 100 | BAC0725\|copA\|sp\|Q59385\|COPA_ECOLI |
| 10280_chromosome | corA | *Phytobacter diazotrophicus* | Pd-PT1 | | BPCHHC_01661 | BAC0641\|corA\|sp\|P0A2R8\|CORA_SALTY | 95.253 | 316 | 15 | 0 | 1 | 316 | 1 | 316 | 0 | 616 | 100 | BAC0641\|corA\|sp\|P0A2R8\|CORA_SALTY |
| 10280_chromosome | corC | *Phytobacter diazotrophicus* | Pd-PT1 | | BPCHHC_02395 | BAC0088\|corC\|sp\|P0A2L3\|CORC_SALTY | 93.836 | 292 | 17 | 1 | 1 | 291 | 1 | 292 | 0 | 529 | 100 | BAC0088\|corC\|sp\|P0A2L3\|CORC_SALTY |
| 10280_chromosome | corD | *Phytobacter diazotrophicus* | Pd-PT1 | | BPCHHC_02765 | BAC0644\|corD\|sp\|Q56017\|APAG_SALTY | 84.8 | 125 | 19 | 0 | 1 | 125 | 1 | 125 | 2.34e-77 | 220 | 100 | BAC0644\|corD\|sp\|Q56017\|APAG_SALTY |
| 10280_chromosome | cpxA | *Phytobacter diazotrophicus* | Pd-PT1 | | BPCHHC_03946 | BAC0532\|cpxA\|tr\|C4WZK5\|C4WZK5_KLEPN | 94.53 | 457 | 25 | 0 | 1 | 457 | 1 | 457 | 0 | 822 | 100 | BAC0532\|cpxA\|tr\|C4WZK5\|C4WZK5_KLEPN |
| 10280_chromosome | cpxR | *Phytobacter diazotrophicus* | Pd-PT1 | | BPCHHC_03945 | BAC0533\|cpxR\|tr\|C4WZK6\|C4WZK6_KLEPN | 96.121 | 232 | 9 | 0 | 1 | 232 | 1 | 232 | 4.62e-155 | 425 | 100 | BAC0533\|cpxR\|tr\|C4WZK6\|C4WZK6_KLEPN |
| 10280_chromosome | cueR/ybbI | *Phytobacter diazotrophicus* | Pd-PT1 | | BPCHHC_02583 | BAC0105\|cueR/ybbI\|sp\|P0A9G4\|CUER_ECO | 84.328 | 134 | 21 | 0 | 1 | 134 | 1 | 134 | 2.71e-86 | 243 | 97 | BAC0105\|cueR/ybbI\|sp\|P0A9G4\|CUER_ECOL |
| 10280_chromosome | cutA | *Phytobacter diazotrophicus* | Pd-PT1 | | BPCHHC_03535 | BAC0113\|cutA\|sp\|P69488\|CUTA_ECOLI | 80.392 | 102 | 20 | 0 | 6 | 107 | 11 | 112 | 8.94e-61 | 177 | 95 | BAC0113\|cutA\|sp\|P69488\|CUTA_ECOLI |
| 10280_chromosome | cutE/lnt | *Phytobacter diazotrophicus* | Pd-PT1 | | BPCHHC_02396 | BAC0115\|cutE/lnt\|sp\|P23930\|LNT_ECOLI | 83.398 | 512 | 85 | 0 | 1 | 512 | 1 | 512 | 0 | 882 | 100 | BAC0115\|cutE/lnt\|sp\|P23930\|LNT_ECOLI |
| 10280_chromosome | dsbA | *Phytobacter diazotrophicus* | Pd-PT1 | | BPCHHC_04006 | BAC0136\|dsbA\|sp\|P0AEG4\|DSBA_ECOLI | 80.769 | 208 | 39 | 1 | 1 | 207 | 1 | 208 | 3,51E-114 | 360 | 100 | BAC0136\|dsbA\|sp\|P0AEG4\|DSBA_ECOLI |
| 10280_chromosome | dsbB | *Phytobacter diazotrophicus* | Pd-PT1 | | BPCHHC_05154 | BAC0137\|dsbB\|sp\|P0A6M2\|DSBB_ECOLI | 82.955 | 176 | 30 | 0 | 1 | 176 | 1 | 176 | 1.18e-112 | 313 | 100 | BAC0137\|dsbB\|sp\|P0A6M2\|DSBB_ECOLI |
| 10280_chromosome | dsbC | *Phytobacter diazotrophicus* | Pd-PT1 | | BPCHHC_01585 | BAC0138\|dsbC\|sp\|P0AEG6\|DSBC_ECOLI | 82.278 | 237 | 41 | 1 | 1 | 237 | 1 | 236 | 5,42E-135 | 412 | 100 | BAC0138\|dsbC\|sp\|P0AEG6\|DSBC_ECOLI |
| 10280_chromosome | emmdR | *Phytobacter diazotrophicus* | Pd-PT1 | | BPCHHC_04881 | BAC0146\|emmdR\|tr\|D5CJ69\|D5CJ69_ENTC | 89.542 | 459 | 48 | 0 | 1 | 459 | 1 | 459 | 0 | 825 | 99 | BAC0146\|emmdR\|tr\|D5CJ69\|D5CJ69_ENTCC |
| 10280_chromosome | emrA | *Phytobacter diazotrophicus* | Pd-PT1 | | BPCHHC_03363 | BAC0147\|emrA\|sp\|P27303\|EMRA_ECOLI | 83.077 | 390 | 66 | 0 | 1 | 390 | 1 | 390 | 0 | 659 | 100 | BAC0147\|emrA\|sp\|P27303\|EMRA_ECOLI |
| 10280_chromosome | emrB | *Phytobacter diazotrophicus* | Pd-PT1 | | BPCHHC_03364 | BAC0148\|emrB\|sp\|P0AEJ0\|EMRB_ECOLI | 94.024 | 502 | 30 | 0 | 1 | 502 | 1 | 502 | 0 | 939 | 98 | BAC0148\|emrB\|sp\|P0AEJ0\|EMRB_ECOLI |
| 10280_chromosome | emrD | *Phytobacter diazotrophicus* | Pd-PT1 | | BPCHHC_02879 | BAC0149\|emrD\|sp\|P31442\|EMRD_ECOLI | 82.308 | 390 | 69 | 0 | 1 | 390 | 1 | 390 | 0 | 566 | 94 | BAC0149\|emrD\|sp\|P31442\|EMRD_ECOLI |
| 10280_chromosome | emrR | *Phytobacter diazotrophicus* | Pd-PT1 | | BPCHHC_03362 | BAC0559\|emrR\|sp\|P0ACR9\|MPRA_ECOLI | 91.429 | 175 | 15 | 0 | 1 | 175 | 1 | 175 | 1,52E-105 | 335 | 99 | BAC0559\|emrR\|sp\|P0ACR9\|MPRA_ECOLI |
| 10280_chromosome | fabI | *Phytobacter diazotrophicus* | Pd-PT1 | | BPCHHC_03223 | BAC0156\|fabI\|sp\|P0AEK4\|FABI_ECOLI | 93.893 | 262 | 16 | 0 | 1 | 262 | 1 | 262 | 0 | 510 | 100 | BAC0156\|fabI\|sp\|P0AEK4\|FABI_ECOLI |
| 10280_chromosome | fieF/yiip | *Phytobacter diazotrophicus* | Pd-PT1 | | BPCHHC_03943 | BAC0167\|fieF/yiip\|sp\|P69380\|FIEF_ECOLI | 88.356 | 292 | 34 | 0 | 1 | 292 | 1 | 292 | 0 | 516 | 99 | BAC0167\|fieF/yiip\|sp\|P69380\|FIEF_ECOLI |
| 10280_chromosome | glpF | *Phytobacter diazotrophicus* | Pd-PT1 | | BPCHHC_03930 | BAC0181\|glpF\|sp\|P0AER0\|GLPF_ECOLI | 89.362 | 282 | 29 | 1 | 1 | 282 | 1 | 281 | 0 | 515 | 100 | BAC0181\|glpF\|sp\|P0AER0\|GLPF_ECOLI |
| 10280_chromosome | ibpA | *Phytobacter diazotrophicus* | Pd-PT1 | | BPCHHC_02889 | BAC0194\|ibpA\|sp\|P0C054\|IBPA_ECOLI | 94.161 | 137 | 8 | 0 | 1 | 137 | 1 | 137 | 9,34E-80 | 265 | 100 | BAC0194\|ibpA\|sp\|P0C054\|IBPA_ECOLI |
| 10280_chromosome | ibpB | *Phytobacter diazotrophicus* | Pd-PT1 | | BPCHHC_02888 | BAC0195\|ibpB\|sp\|P0C058\|IBPB_ECOLI | 80.986 | 142 | 27 | 0 | 1 | 142 | 1 | 142 | 2,54E-70 | 244 | 100 | BAC0195\|ibpB\|sp\|P0C058\|IBPB_ECOLI |
| 10280_chromosome | iclR | *Phytobacter diazotrophicus* | Pd-PT1 | | BPCHHC_04021 | BAC0196\|iclR\|sp\|P16528\|ICLR_ECOLI | 87.591 | 274 | 34 | 0 | 1 | 274 | 1 | 274 | 0 | 497 | 99 | BAC0196\|iclR\|sp\|P16528\|ICLR_ECOLI |
| 10280_chromosome | kexD | *Phytobacter diazotrophicus* | Pd-PT1 | | BPCHHC_02324 | BAC0492\|kexD\|tr\|A6TA71\|A6TA71_KLEP7 | 85.921 | 1037 | 146 | 0 | 1 | 1037 | 1 | 1037 | 0 | 1835 | 99 | BAC0492\|kexD\|tr\|A6TA71\|A6TA71_KLEP7 |
| 10280_chromosome | kpnE | *Phytobacter diazotrophicus* | Pd-PT1 | | BPCHHC_05309 | BAC0476\|kpnE\|tr\|C4X7Z3\|C4X7Z3_KLEPN | 81.667 | 120 | 22 | 0 | 1 | 120 | 1 | 120 | 1.63e-65 | 189 | 100 | BAC0476\|kpnE\|tr\|C4X7Z3\|C4X7Z3_KLEPN |
| 10280_chromosome | kpnF | *Phytobacter diazotrophicus* | Pd-PT1 | | BPCHHC_05308 | BAC0477\|kpnF\|tr\|C4X7Z4\|C4X7Z4_KLEPN | 83.486 | 109 | 18 | 0 | 1 | 109 | 1 | 109 | 6.4e-63 | 182 | 100 | BAC0477\|kpnF\|tr\|C4X7Z4\|C4X7Z4_KLEPN |
| 10280_chromosome | kpnO | *Phytobacter diazotrophicus* | Pd-PT1 | | BPCHHC_03797 | BAC0529\|kpnO\|tr\|C4XBC3\|C4XBC3_KLEPN | 82.4 | 375 | 54 | 3 | 1 | 373 | 1 | 365 | 0 | 606 | 100 | BAC0529\|kpnO\|tr\|C4XBC3\|C4XBC3_KLEPN |
| 10280_chromosome | marA | *Phytobacter diazotrophicus* | Pd-PT1 | | BPCHHC_01776 | BAC0560\|marA\|sp\|P0ACH5\|MARA_ECOLI | 92.126 | 127 | 10 | 0 | 1 | 127 | 1 | 127 | 2,63E-71 | 245 | 100 | BAC0560\|marA\|sp\|P0ACH5\|MARA_ECOLI |
| 10280_chromosome | marR | *Phytobacter diazotrophicus* | Pd-PT1 | | BPCHHC_01775 | BAC0561\|marR\|sp\|P27245\|MARR_ECOLI | 86.806 | 144 | 19 | 0 | 11 | 154 | 1 | 144 | 8.17e-94 | 263 | 94 | BAC0561\|marR\|sp\|P27245\|MARR_ECOLI |
| 10280_chromosome | mdfA/cmr | *Phytobacter diazotrophicus* | Pd-PT1 | | BPCHHC_01174 | BAC0208\|mdfA/cmr\|sp\|P0AEY8\|MDFA_ECO | 87.286 | 409 | 52 | 0 | 1 | 409 | 1 | 409 | 0 | 716 | 99 | BAC0208\|mdfA/cmr\|sp\|P0AEY8\|MDFA_ECOL |
| 10280_chromosome | mdtB/yegN | *Phytobacter diazotrophicus* | Pd-PT1 | | BPCHHC_02041 | BAC0211\|mdtB/yegN\|sp\|P76398\|MDTB_ECO | 90.192 | 1040 | 102 | 0 | 1 | 1040 | 1 | 1040 | 0 | 1837 | 100 | BAC0211\|mdtB/yegN\|sp\|P76398\|MDTB_ECOL |
| 10280_chromosome | mdtC/yegO | *Phytobacter diazotrophicus* | Pd-PT1 | | BPCHHC_02042 | BAC0212\|mdtC/yegO\|sp\|P76399\|MDTC_ECO | 89.561 | 1025 | 107 | 0 | 1 | 1025 | 1 | 1025 | 0 | 1819 | 100 | BAC0212\|mdtC/yegO\|sp\|P76399\|MDTC_ECO |
| 10280_chromosome | mdtG/yceE | *Phytobacter diazotrophicus* | Pd-PT1 | | BPCHHC_00399 | BAC0215\|mdtG/yceE\|sp\|P25744\|MDTG_ECO | 83.168 | 404 | 68 | 0 | 2 | 405 | 5 | 408 | 0 | 660 | 99 | BAC0215\|mdtG/yceE\|sp\|P25744\|MDTG_ECO |
| 10280_chromosome | mdtK/ydhE | *Phytobacter diazotrophicus* | Pd-PT1 | | BPCHHC_02222 | BAC0218\|mdtK/ydhE\|sp\|P37340\|MDTK_ECO | 89.278 | 457 | 49 | 0 | 1 | 457 | 1 | 457 | 0 | 814 | 100 | BAC0218\|mdtK/ydhE\|sp\|P37340\|MDTK_ECOL |
| 10280_chromosome | mgtA | *Phytobacter diazotrophicus* | Pd-PT1 | | BPCHHC_01915 | BAC0087\|mgtA\|sp\|P0ABB8\|ATMA_ECOLI | 85.128 | 901 | 131 | 1 | 1 | 901 | 1 | 898 | 0 | 1600 | 100 | BAC0087\|mgtA\|sp\|P0ABB8\|ATMA_ECOLI |

| | | | | | | | | | | | | | | | | | | |
|---|---|---|---|---|---|---|---|---|---|---|---|---|---|---|---|---|---|---|
| 10280_chromosome | mntH/yfeP | *Phytobacter diazotrophicus* | Pd-PT1 | | BPCHHC_04656 | BAC0251\|mntH/yfeP\|sp\|P0A769\|MNTH_ECO | 90.291 | 412 | 40 | 0 | 1 | 412 | 1 | 412 | 0 | 731 | 100 | BAC0251\|mntH/yfeP\|sp\|P0A769\|MNTH_ECOL |
| 10280_chromosome | mntP/yebN | *Phytobacter diazotrophicus* | Pd-PT1 | | BPCHHC_01092 | BAC0252\|mntP/yebN\|sp\|P76264\|MNTP_ECO | 82.796 | 186 | 32 | 0 | 1 | 186 | 1 | 186 | 2.72e-113 | 316 | 99 | BAC0252\|mntP/yebN\|sp\|P76264\|MNTP_ECO |
| 10280_chromosome | mntR | *Phytobacter diazotrophicus* | Pd-PT1 | | BPCHHC_04590 | BAC0253\|mntR\|sp\|P0A9F1\|MNTR_ECOLI | 89.542 | 153 | 15 | 1 | 1 | 152 | 1 | 153 | 6,73E-81 | 269 | 97 | BAC0253\|mntR\|sp\|P0A9F1\|MNTR_ECOLI |
| 10280_chromosome | modA | *Phytobacter diazotrophicus* | Pd-PT1 | | BPCHHC_04648 | BAC0609\|modA\|sp\|P37329\|MODA_ECOLI | 83.529 | 255 | 42 | 0 | 1 | 255 | 1 | 255 | 6.3e-160 | 439 | 99 | BAC0609\|modA\|sp\|P37329\|MODA_ECOLI |
| 10280_chromosome | modB | *Phytobacter diazotrophicus* | Pd-PT1 | | BPCHHC_04647 | BAC0610\|modB\|sp\|P0AF01\|MODB_ECOLI | 91.703 | 229 | 19 | 0 | 1 | 229 | 1 | 229 | 1.23e-140 | 388 | 100 | BAC0610\|modB\|sp\|P0AF01\|MODB_ECOLI |
| 10280_chromosome | modC | *Phytobacter diazotrophicus* | Pd-PT1 | | BPCHHC_04646 | BAC0611\|modC\|sp\|P09833\|MODC_ECOLI | 85.795 | 352 | 50 | 0 | 1 | 352 | 1 | 352 | 0 | 583 | 100 | BAC0611\|modC\|sp\|P09833\|MODC_ECOLI |
| 10280_chromosome | modE | *Phytobacter diazotrophicus* | Pd-PT1 | | BPCHHC_04651 | BAC0608\|modE\|sp\|P0A9G8\|MODE_ECOLI | 82.061 | 262 | 47 | 0 | 1 | 262 | 1 | 262 | 1.69e-141 | 393 | 100 | BAC0608\|modE\|sp\|P0A9G8\|MODE_ECOLI |
| 10280_chromosome | nfsA | *Phytobacter diazotrophicus* | Pd-PT1 | | BPCHHC_01158 | BAC0540\|nfsA\|sp\|P17117\|NFSA_ECOLI | 81.667 | 240 | 44 | 0 | 1 | 240 | 1 | 240 | 3,13E-128 | 398 | 100 | BAC0540\|nfsA\|sp\|P17117\|NFSA_ECOLI |
| 10280_chromosome | nikA | *Phytobacter diazotrophicus* | Pd-PT1 | | BPCHHC_00873 | BAC0270\|nikA\|sp\|P33590\|NIKA_ECOLI | 80.88 | 523 | 100 | 0 | 1 | 523 | 2 | 524 | 0 | 899 | 100 | BAC0270\|nikA\|sp\|P33590\|NIKA_ECOLI |
| 10280_chromosome | nikB | *Phytobacter diazotrophicus* | Pd-PT1 | | BPCHHC_00872 | BAC0271\|nikB\|sp\|P33591\|NIKB_ECOLI | 84.076 | 314 | 50 | 0 | 1 | 314 | 1 | 314 | 0 | 548 | 100 | BAC0271\|nikB\|sp\|P33591\|NIKB_ECOLI |
| 10280_chromosome | nikC | *Phytobacter diazotrophicus* | Pd-PT1 | | BPCHHC_00871 | BAC0272\|nikC\|sp\|P0AFA9\|NIKC_ECOLI | 84.477 | 277 | 43 | 0 | 1 | 277 | 1 | 277 | 5.59e-163 | 449 | 100 | BAC0272\|nikC\|sp\|P0AFA9\|NIKC_ECOLI |
| 10280_chromosome | nikR | *Phytobacter diazotrophicus* | Pd-PT1 | | BPCHHC_00868 | BAC0275\|nikR\|sp\|P0A6Z6\|NIKR_ECOLI | 81.818 | 132 | 24 | 0 | 1 | 132 | 1 | 132 | 2.55e-68 | 198 | 89 | BAC0275\|nikR\|sp\|P0A6Z6\|NIKR_ECOLI |
| 10280_chromosome | oqxA | *Phytobacter diazotrophicus* | Pd-PT1 | | BPCHHC_05106 | BAC0294\|oqxA\|tr\|Q69HW3\|Q69HW3_ECOL | 90.537 | 391 | 37 | 0 | 1 | 391 | 1 | 391 | 0 | 684 | 100 | BAC0294\|oqxA\|tr\|Q69HW3\|Q69HW3_ECOLX |
| 10280_chromosome | oqxB | *Phytobacter diazotrophicus* | Pd-PT1 | | BPCHHC_05105 | BAC0295\|oqxB\|tr\|Q69HW2\|Q69HW2_ECOL | 96.952 | 1050 | 32 | 0 | 1 | 1050 | 1 | 1050 | 0 | 2056 | 100 | BAC0295\|oqxB\|tr\|Q69HW2\|Q69HW2_ECOLX |
| 10280_chromosome | ostA/lptD | *Phytobacter diazotrophicus* | Pd-PT1 | | BPCHHC_02769 | BAC0296\|ostA/lptD\|sp\|P31554\|LPTD_ECOL | 82.398 | 784 | 134 | 3 | 9 | 788 | 1 | 784 | 0 | 1366 | 99 | BAC0296\|ostA/lptD\|sp\|P31554\|LPTD_ECOLI |
| 10280_chromosome | oxyRkp | *Phytobacter diazotrophicus* | Pd-PT1 | | BPCHHC_03893 | BAC0536\|oxyRkp\|tr\|C4WZN6\|C4WZN6_KLE | 97.705 | 305 | 7 | 0 | 1 | 305 | 1 | 305 | 0 | 611 | 100 | BAC0536\|oxyRkp\|tr\|C4WZN6\|C4WZN6_KLEP |
| 10280_chromosome | pcoA | *Phytobacter diazotrophicus* | Pd-PT1 | | BPCHHC_00341 | BAC0303\|pcoA\|sp\|Q47452\|PCOA_ECOLX | 100 | 605 | 0 | 0 | 1 | 605 | 1 | 605 | 0 | 1255 | 100 | BAC0303\|pcoA\|sp\|Q47452\|PCOA_ECOLX |
| 10280_chromosome | pcoB | *Phytobacter diazotrophicus* | Pd-PT1 | | BPCHHC_00340 | BAC0304\|pcoB\|sp\|Q47453\|PCOB_ECOLX | 100 | 296 | 0 | 0 | 3 | 298 | 1 | 296 | 0 | 609 | 99 | BAC0304\|pcoB\|sp\|Q47453\|PCOB_ECOLX |
| 10280_chromosome | pcoC | *Phytobacter diazotrophicus* | Pd-PT1 | | BPCHHC_00339 | BAC0305\|pcoC\|sp\|Q47454\|PCOC_ECOLX | 100 | 126 | 0 | 0 | 1 | 126 | 1 | 126 | 1,04E-75 | 256 | 100 | BAC0305\|pcoC\|sp\|Q47454\|PCOC_ECOLX |
| 10280_chromosome | pcoD | *Phytobacter diazotrophicus* | Pd-PT1 | | BPCHHC_00338 | BAC0306\|pcoD\|sp\|Q47455\|PCOD_ECOLX | 99.676 | 309 | 1 | 0 | 1 | 309 | 1 | 309 | 0 | 611 | 100 | BAC0306\|pcoD\|sp\|Q47455\|PCOD_ECOLX |
| 10280_chromosome | pcoE | *Phytobacter diazotrophicus* | Pd-PT1 | | BPCHHC_00335 | BAC0307\|pcoE\|sp\|Q47459\|PCOE_ECOLX | 90.972 | 144 | 13 | 0 | 1 | 144 | 1 | 144 | 1.94e-83 | 237 | 100 | BAC0307\|pcoE\|sp\|Q47459\|PCOE_ECOLX |
| 10280_chromosome | pcoR | *Phytobacter diazotrophicus* | Pd-PT1 | | BPCHHC_00337 | BAC0308\|pcoR\|sp\|Q47456\|PCOR_ECOLX | 99.558 | 226 | 1 | 0 | 1 | 226 | 1 | 226 | 4.31e-167 | 455 | 100 | BAC0308\|pcoR\|sp\|Q47456\|PCOR_ECOLX |
| 10280_chromosome | pcoS | *Phytobacter diazotrophicus* | Pd-PT1 | | BPCHHC_00336 | BAC0309\|pcoS\|sp\|Q47457\|PCOS_ECOLX | 98.712 | 466 | 6 | 0 | 1 | 466 | 1 | 466 | 0 | 945 | 100 | BAC0309\|pcoS\|sp\|Q47457\|PCOS_ECOLX |
| 10280_chromosome | phoB | *Phytobacter diazotrophicus* | Pd-PT1 | | BPCHHC_00480 | BAC0530\|phoB\|tr\|C4X6T6\|C4X6T6_KLEPN | 90.991 | 222 | 20 | 0 | 1 | 222 | 15 | 236 | 3,26E-136 | 417 | 99 | BAC0530\|phoB\|tr\|C4X6T6\|C4X6T6_KLEPN |
| 10280_chromosome | phoR | *Phytobacter diazotrophicus* | Pd-PT1 | | BPCHHC_00479 | BAC0531\|phoR\|tr\|C4X6T5\|C4X6T5_KLEPN | 81.59 | 478 | 87 | 1 | 1 | 477 | 5 | 482 | 0 | 827 | 99 | BAC0531\|phoR\|tr\|C4X6T5\|C4X6T5_KLEPN |
| 10280_chromosome | pitA | *Phytobacter diazotrophicus* | Pd-PT1 | | BPCHHC_00110 | BAC0312\|pitA\|sp\|P0AFJ7\|PITA_ECOLI | 86.172 | 499 | 68 | 1 | 1 | 498 | 1 | 499 | 0 | 848 | 100 | BAC0312\|pitA\|sp\|P0AFJ7\|PITA_ECOLI |
| 10280_chromosome | pstA | *Phytobacter diazotrophicus* | Pd-PT1 | | BPCHHC_02919 | BAC0315\|pstA\|sp\|P07654\|PSTA_ECOLI | 91.525 | 295 | 25 | 0 | 1 | 295 | 1 | 295 | 0 | 544 | 100 | BAC0315\|pstA\|sp\|P07654\|PSTA_ECOLI |
| 10280_chromosome | pstB | *Phytobacter diazotrophicus* | Pd-PT1 | | BPCHHC_02918 | BAC0316\|pstB\|sp\|P0AAH0\|PSTB_ECOLI | 97.276 | 257 | 7 | 0 | 1 | 257 | 1 | 257 | 0 | 526 | 100 | BAC0316\|pstB\|sp\|P0AAH0\|PSTB_ECOLI |
| 10280_chromosome | pstC | *Phytobacter diazotrophicus* | Pd-PT1 | | BPCHHC_02920 | BAC0317\|pstC\|sp\|P0AGH8\|PSTC_ECOLI | 94.984 | 319 | 16 | 0 | 1 | 319 | 1 | 319 | 0 | 594 | 100 | BAC0317\|pstC\|sp\|P0AGH8\|PSTC_ECOLI |
| 10280_chromosome | pstS | *Phytobacter diazotrophicus* | Pd-PT1 | | BPCHHC_02921 | BAC0318\|pstS\|sp\|P0AG82\|PSTS_ECOLI | 87.861 | 346 | 42 | 0 | 1 | 346 | 1 | 346 | 0 | 602 | 100 | BAC0318\|pstS\|sp\|P0AG82\|PSTS_ECOLI |
| 10280_chromosome | rcnR/yohL | *Phytobacter diazotrophicus* | Pd-PT1 | | BPCHHC_03068 | BAC0332\|rcnR/yohL\|sp\|P64530\|RCNR_ECO | 87.778 | 90 | 11 | 0 | 1 | 90 | 1 | 90 | 2,23E-39 | 161 | 100 | BAC0332\|rcnR/yohL\|sp\|P64530\|RCNR_ECOL |
| 10280_chromosome | robA | *Phytobacter diazotrophicus* | Pd-PT1 | | BPCHHC_02693 | BAC0334\|robA\|sp\|P0ACI0\|ROB_ECOLI | 81.315 | 289 | 54 | 0 | 1 | 289 | 1 | 289 | 2,26E-164 | 494 | 100 | BAC0334\|robA\|sp\|P0ACI0\|ROB_ECOLI |
| 10280_chromosome | rpoS | *Phytobacter diazotrophicus* | Pd-PT1 | | BPCHHC_02358 | BAC0335\|rpoS\|sp\|P35540\|RPOS_SHIFL | 98.788 | 330 | 4 | 0 | 1 | 330 | 1 | 330 | 0 | 652 | 100 | BAC0335\|rpoS\|sp\|P35540\|RPOS_SHIFL |
| 10280_chromosome | silA | *Phytobacter diazotrophicus* | Pd-PT1 | | BPCHHC_00348 | BAC0341\|silA\|sp\|Q9ZHC9\|SILA_SALTM | 99.332 | 1048 | 7 | 0 | 1 | 1048 | 1 | 1048 | 0 | 2106 | 100 | BAC0341\|silA\|sp\|Q9ZHC9\|SILA_SALTM |
| 10280_chromosome | silB | *Phytobacter diazotrophicus* | Pd-PT1 | | BPCHHC_00349 | BAC0342\|silB\|sp\|Q9ZHD0\|SILB_SALTM | 96.279 | 430 | 16 | 0 | 1 | 430 | 1 | 430 | 0 | 858 | 100 | BAC0342\|silB\|sp\|Q9ZHD0\|SILB_SALTM |
| 10280_chromosome | silC | *Phytobacter diazotrophicus* | Pd-PT1 | | BPCHHC_00351 | BAC0343\|silC\|sp\|Q9ZHD2\|SILC_SALTM | 96.746 | 461 | 15 | 0 | 1 | 461 | 1 | 461 | 0 | 908 | 100 | BAC0343\|silC\|sp\|Q9ZHD2\|SILC_SALTM |
| 10280_chromosome | silE | *Phytobacter diazotrophicus* | Pd-PT1 | | BPCHHC_00354 | BAC0344\|silE\|sp\|Q9Z4N3\|SILE_SALTM | 80.42 | 143 | 28 | 0 | 1 | 143 | 1 | 143 | 1.19e-84 | 239 | 100 | BAC0344\|silE\|sp\|Q9Z4N3\|SILE_SALTM |
| 10280_chromosome | silF | *Phytobacter diazotrophicus* | Pd-PT1 | | BPCHHC_00350 | tr\|R4WBT7\|R4WBT7_KLEPN | 97.436 | 117 | 3 | 0 | 1 | 117 | 1 | 117 | 1.37e-82 | 232 | 100 | tr\|R4WBT7\|R4WBT7_KLEPN |
| 10280_chromosome | silP | *Phytobacter diazotrophicus* | Pd-PT1 | | BPCHHC_00346 | BAC0346\|silP\|sp\|Q9ZHC7\|SILP_SALTM | 98.157 | 814 | 14 | 1 | 1 | 813 | 11 | 824 | 0 | 1625 | 100 | BAC0346\|silP\|sp\|Q9ZHC7\|SILP_SALTM |
| 10280_chromosome | silR | *Phytobacter diazotrophicus* | Pd-PT1 | | BPCHHC_00352 | BAC0347\|silR\|sp\|Q9ZHD3\|SILR_SALTM | 92.982 | 228 | 14 | 2 | 1 | 226 | 1 | 228 | 1,07E-136 | 419 | 100 | BAC0347\|silR\|sp\|Q9ZHD3\|SILR_SALTM |
| 10280_chromosome | silS | *Phytobacter diazotrophicus* | Pd-PT1 | | BPCHHC_00353 | BAC0348\|silS\|sp\|Q9ZHD4\|SILS_SALTM | 92.713 | 494 | 32 | 3 | 1 | 490 | 1 | 494 | 0 | 922 | 99 | BAC0348\|silS\|sp\|Q9ZHD4\|SILS_SALTM |
| 10280_chromosome | smdA | *Phytobacter diazotrophicus* | Pd-PT1 | | BPCHHC_04382 | BAC0353\|smdA\|tr\|A7VN01\|A7VN01_SERMA | 81.261 | 587 | 110 | 0 | 1 | 587 | 1 | 587 | 0 | 951 | 100 | BAC0353\|smdA\|tr\|A7VN01\|A7VN01_SERMA |
| 10280_chromosome | sodA | *Phytobacter diazotrophicus* | Pd-PT1 | | BPCHHC_03950 | BAC0368\|sodA\|sp\|P00448\|SODM_ECOLI | 97.087 | 206 | 6 | 0 | 1 | 206 | 1 | 206 | 1,32E-136 | 417 | 100 | BAC0368\|sodA\|sp\|P00448\|SODM_ECOLI |
| 10280_chromosome | sodB | *Phytobacter diazotrophicus* | Pd-PT1 | | BPCHHC_02233 | BAC0707\|sodB\|sp\|P0AGD3\|SODF_ECOLI | 90.674 | 193 | 18 | 0 | 1 | 193 | 1 | 193 | 2,05E-117 | 367 | 100 | BAC0707\|sodB\|sp\|P0AGD3\|SODF_ECOLI |
| 10280_chromosome | soxR | *Phytobacter diazotrophicus* | Pd-PT1 | | BPCHHC_04083 | BAC0370\|soxR\|sp\|P0ACS2\|SOXR_ECOLI | 88.816 | 152 | 17 | 0 | 1 | 152 | 1 | 152 | 7,89E-86 | 281 | 100 | BAC0370\|soxR\|sp\|P0ACS2\|SOXR_ECOLI |
| 10280_chromosome | soxS | *Phytobacter diazotrophicus* | Pd-PT1 | | BPCHHC_04082 | BAC0371\|soxS\|sp\|P0A9E2\|SOXS_ECOLI | 90.476 | 105 | 10 | 0 | 1 | 105 | 1 | 105 | 3.8e-69 | 197 | 98 | BAC0371\|soxS\|sp\|P0A9E2\|SOXS_ECOLI |
| 10280_chromosome | sugE | *Phytobacter diazotrophicus* | Pd-PT1 | | BPCHHC_03550 | BAC0378\|sugE\|sp\|P69937\|SUGE_ECOLI | 87.5 | 104 | 13 | 0 | 1 | 104 | 1 | 104 | 3.32e-59 | 172 | 99 | BAC0378\|sugE\|sp\|P69937\|SUGE_ECOLI |
| 10280_chromosome | tolC | *Phytobacter diazotrophicus* | Pd-PT1 | | BPCHHC_01375 | BAC0393\|tolC\|sp\|P02930\|TOLC_ECOLI | 86.57 | 484 | 61 | 2 | 1 | 480 | 1 | 484 | 0 | 825 | 99 | BAC0393\|tolC\|sp\|P02930\|TOLC_ECOLI |
| 10280_chromosome | ychH | *Phytobacter diazotrophicus* | Pd-PT1 | | BPCHHC_03316 | BAC0434\|ychH\|sp\|P0AB49\|YCHH_ECOLI | 88.043 | 92 | 10 | 1 | 1 | 91 | 1 | 92 | 9,57E-32 | 140 | 100 | BAC0434\|ychH\|sp\|P0AB49\|YCHH_ECOLI |
| 10280_chromosome | yieF | *Phytobacter diazotrophicus* | Pd-PT1 | | BPCHHC_02911 | BAC0541\|yieF\|sp\|P0AGE6\|YIEF_ECOLI | 86.631 | 187 | 25 | 0 | 1 | 187 | 1 | 187 | 2.32e-122 | 338 | 99 | BAC0541\|yieF\|sp\|P0AGE6\|YIEF_ECOLI |
| 10280_chromosome | zntR/yhdM | *Phytobacter diazotrophicus* | Pd-PT1 | | BPCHHC_04760 | BAC0462\|zntR/yhdM\|sp\|P0ACS5\|ZNTR_ECO | 86.861 | 137 | 18 | 0 | 1 | 137 | 1 | 137 | 9.85e-90 | 252 | 99 | BAC0462\|zntR/yhdM\|sp\|P0ACS5\|ZNTR_ECO |
| 10280_chromosome | znuB/yebI | *Phytobacter diazotrophicus* | Pd-PT1 | | BPCHHC_01047 | BAC0464\|znuB/yebI\|sp\|P39832\|ZNUB_ECO | 93.103 | 261 | 18 | 0 | 1 | 261 | 1 | 261 | 2,35E-158 | 476 | 100 | BAC0464\|znuB/yebI\|sp\|P39832\|ZNUB_ECOL |
| 10280_chromosome | znuC/yebM | *Phytobacter diazotrophicus* | Pd-PT1 | | BPCHHC_01048 | BAC0465\|znuC/yebM\|sp\|P0A9X1\|ZNUC_EC | 88 | 250 | 30 | 0 | 1 | 250 | 1 | 250 | 2,53E-148 | 450 | 99 | BAC0465\|znuC/yebM\|sp\|P0A9X1\|ZNUC_ECO |
| 10280_chromosome | zraR/hydH | *Phytobacter diazotrophicus* | Pd-PT1 | | BPCHHC_05380 | BAC0467\|zraR/hydH\|sp\|P14375\|ZRAR_ECO | 83.296 | 443 | 72 | 1 | 1 | 443 | 1 | 441 | 0 | 745 | 100 | BAC0467\|zraR/hydH\|sp\|P14375\|ZRAR_ECOL |
| 10280_chromosome | zupT/ygiE | *Phytobacter diazotrophicus* | Pd-PT1 | | BPCHHC_01371 | BAC0469\|zupT/ygiE\|sp\|P0A8H3\|ZUPT_ECO | 88.803 | 259 | 27 | 1 | 1 | 259 | 1 | 257 | 9,00E-142 | 431 | 100 | BAC0469\|zupT/ygiE\|sp\|P0A8H3\|ZUPT_ECOL |
| 10280_chromosome | zur/yjbK | *Phytobacter diazotrophicus* | Pd-PT1 | | BPCHHC_04062 | BAC0470\|zur/yjbK\|sp\|P0AC51\|ZUR_ECOLI | 88.304 | 171 | 20 | 0 | 1 | 171 | 1 | 171 | 2.17e-114 | 317 | 100 | BAC0470\|zur/yjbK\|sp\|P0AC51\|ZUR_ECOLI |
| 10282_plasmid_0 | merA | *Phytobacter diazotrophicus* | Pd-PT1 | 1 | NMLNDL_0074 | sp\|P94702\|MERA_ENTAG | 99.465 | 561 | 3 | 0 | 1 | 561 | 1 | 561 | 0 | 1131 | 100 | sp\|P94702\|MERA_ENTAG |
| 10282_plasmid_0 | merC | *Phytobacter diazotrophicus* | Pd-PT1 | 1 | NMLNDL_0075 | BAC0664\|merC\|tr\|O66048\|O66048_PSEST | 80.142 | 141 | 28 | 0 | 1 | 141 | 1 | 141 | 2,01E-63 | 226 | 100 | BAC0664\|merC\|tr\|O66048\|O66048_PSEST |
| 10282_plasmid_0 | merD | *Phytobacter diazotrophicus* | Pd-PT1 | 1 | NMLNDL_0073 | sp\|P0A2Q7\|MERD_ENTAG | 100 | 121 | 0 | 0 | 1 | 121 | 1 | 121 | 1.72e-83 | 235 | 100 | sp\|P0A2Q7\|MERD_ENTAG |
| 10282_plasmid_0 | merE | *Phytobacter diazotrophicus* | Pd-PT1 | 1 | NMLNDL_0072 | BAC0672\|merE\|tr\|Q79BE4\|Q79BE4_PSEST | 96.154 | 78 | 3 | 0 | 1 | 78 | 1 | 78 | 2,00E-51 | 150 | 100 | BAC0672\|merE\|tr\|Q79BE4\|Q79BE4_PSEST |
| 10282_plasmid_0 | merP | *Phytobacter diazotrophicus* | Pd-PT1 | 1 | NMLNDL_0076 | sp\|P0A218\|MERP_ENTCL | 100 | 91 | 0 | 0 | 1 | 91 | 1 | 91 | 9,90E-49 | 182 | 100 | sp\|P0A218\|MERP_ENTCL |
| 10282_plasmid_0 | merR | *Phytobacter diazotrophicus* | Pd-PT1 | 1 | NMLNDL_0078 | BAC0689\|merR\|tr\|Q934S8\|Q934S8_THIFE | 88.742 | 151 | 17 | 0 | 1 | 151 | 1 | 151 | 1.76e-98 | 275 | 100 | BAC0689\|merR\|tr\|Q934S8\|Q934S8_THIFE |
| 10282_plasmid_0 | merT | *Phytobacter diazotrophicus* | Pd-PT1 | 1 | NMLNDL_0077 | sp\|P94700\|MERT_ENTAG | 100 | 120 | 0 | 0 | 2 | 121 | 7 | 126 | 2.75e-84 | 237 | 99 | sp\|P94700\|MERT_ENTAG |
| 10282_plasmid_0 | qacEdelta1 | *Phytobacter diazotrophicus* | Pd-PT1 | 1 | NMLNDL_0135 | BAC0323\|qacEdelta1\|tr\|Q7BQY4\|Q7BQY4_P | 100 | 115 | 0 | 0 | 1 | 115 | 1 | 115 | 2,07E-61 | 219 | 100 | BAC0323\|qacEdelta1\|tr\|Q7BQY4\|Q7BQY4_PS |
| 10282_chromosome | acrA | *Phytobacter diazotrophicus* | Pd-PT1 | | NFIPMO_04173 | BAC0005\|acrA\|sp\|P0AE06\|ACRA_ECOLI | 84.171 | 398 | 62 | 1 | 1 | 398 | 1 | 397 | 0 | 642 | 100 | BAC0005\|acrA\|sp\|P0AE06\|ACRA_ECOLI |
| 10282_chromosome | acrB | *Phytobacter diazotrophicus* | Pd-PT1 | | NFIPMO_04172 | BAC0006\|acrB\|sp\|P31224\|ACRB_ECOLI | 89.228 | 1049 | 113 | 0 | 1 | 1049 | 1 | 1049 | 0 | 1907 | 100 | BAC0006\|acrB\|sp\|P31224\|ACRB_ECOLI |
| 10282_chromosome | acrD | *Phytobacter diazotrophicus* | Pd-PT1 | | NFIPMO_02804 | BAC0563\|acrD\|tr\|Q8ZN77\|Q8ZN77_SALTY | 90.725 | 1035 | 96 | 0 | 1 | 1035 | 1 | 1035 | 0 | 1945 | 99 | BAC0563\|acrD\|tr\|Q8ZN77\|Q8ZN77_SALTY |
| 10282_chromosome | actP/yjcG | *Phytobacter diazotrophicus* | Pd-PT1 | | NFIPMO_05369 | BAC0564\|actP/yjcG\|sp\|P32705\|ACTP_ECOL | 90.71 | 549 | 51 | 0 | 1 | 549 | 1 | 549 | 0 | 1009 | 100 | BAC0564\|actP/yjcG\|sp\|P32705\|ACTP_ECOLI |
| 10282_chromosome | arsB | *Phytobacter diazotrophicus* | Pd-PT1 | | NFIPMO_03501 | BAC0577\|arsB\|sp\|P74985\|ARSB_YEREN | 90.443 | 429 | 41 | 0 | 1 | 429 | 1 | 429 | 0 | 769 | 100 | BAC0577\|arsB\|sp\|P74985\|ARSB_YEREN |
| 10282_chromosome | arsC | *Phytobacter diazotrophicus* | Pd-PT1 | | NFIPMO_00411 | BAC0584\|arsC\|sp\|O50595\|ARSC_ACIMA | 92.199 | 141 | 11 | 0 | 1 | 141 | 1 | 141 | 3,26E-80 | 269 | 100 | BAC0584\|arsC\|sp\|O50595\|ARSC_ACIMA |
| 10282_chromosome | arsC | *Phytobacter diazotrophicus* | Pd-PT1 | | NFIPMO_03502 | BAC0584\|arsC\|sp\|O50595\|ARSC_ACIMA | 83.688 | 141 | 23 | 0 | 1 | 141 | 1 | 141 | 3,01E-75 | 256 | 100 | BAC0584\|arsC\|sp\|O50595\|ARSC_ACIMA |
| 10282_chromosome | arsH | *Phytobacter diazotrophicus* | Pd-PT1 | | NFIPMO_03499 | BAC0034\|arsH\|tr\|E8PS81\|E8PS81_YERPE | 92.241 | 232 | 18 | 0 | 1 | 232 | 1 | 232 | 7,10E-150 | 450 | 100 | BAC0034\|arsH\|tr\|E8PS81\|E8PS81_YERPE |
| 10282_chromosome | arsR | *Phytobacter diazotrophicus* | Pd-PT1 | | NFIPMO_03500 | BAC0588\|arsR\|tr\|P74986\|P74986_YEREN | 82.178 | 101 | 17 | 1 | 1 | 100 | 1 | 101 | 9.43e-59 | 172 | 94 | BAC0588\|arsR\|tr\|P74986\|P74986_YEREN |
| 10282_chromosome | baeR | *Phytobacter diazotrophicus* | Pd-PT1 | | NFIPMO_01449 | BAC0039\|baeR\|sp\|P69228\|BAER_ECOLI | 93.75 | 240 | 15 | 0 | 1 | 240 | 1 | 240 | 7,63E-154 | 461 | 100 | BAC0039\|baeR\|sp\|P69228\|BAER_ECOLI |
| 10282_chromosome | bcr | *Phytobacter diazotrophicus* | Pd-PT1 | | NFIPMO_04844 | BAC0041\|bcr\|sp\|P28246\|BCR_ECOLI | 85.859 | 396 | 56 | 0 | 1 | 396 | 1 | 396 | 0 | 662 | 99 | BAC0041\|bcr\|sp\|P28246\|BCR_ECOLI |
| 10282_chromosome | bhsA/ycfR/com | *Phytobacter diazotrophicus* | Pd-PT1 | | NFIPMO_03959 | BAC0049\|bhsA/ycfR/comC\|sp\|P0AB40\|BHSA | 81.176 | 85 | 16 | 0 | 1 | 85 | 1 | 85 | 2,21E-31 | 141 | 100 | BAC0049\|bhsA/ycfR/comC\|sp\|P0AB40\|BHSA_ |
| 10282_chromosome | copA | *Phytobacter diazotrophicus* | Pd-PT1 | | NFIPMO_00745 | BAC0725\|copA\|sp\|Q59385\|COPA_ECOLI | 85.252 | 834 | 122 | 1 | 1 | 833 | 1 | 834 | 0 | 1394 | 100 | BAC0725\|copA\|sp\|Q59385\|COPA_ECOLI |
| 10282_chromosome | corA | *Phytobacter diazotrophicus* | Pd-PT1 | | NFIPMO_01802 | BAC0641\|corA\|sp\|P0A2R8\|CORA_SALTY | 95.253 | 316 | 15 | 0 | 1 | 316 | 1 | 316 | 0 | 616 | 100 | BAC0641\|corA\|sp\|P0A2R8\|CORA_SALTY |
| 10282_chromosome | corC | *Phytobacter diazotrophicus* | Pd-PT1 | | NFIPMO_01559 | BAC0088\|corC\|sp\|P0A2L3\|CORC_SALTY | 93.836 | 292 | 17 | 1 | 1 | 291 | 1 | 292 | 0 | 529 | 100 | BAC0088\|corC\|sp\|P0A2L3\|CORC_SALTY |
| 10282_chromosome | corD | *Phytobacter diazotrophicus* | Pd-PT1 | | NFIPMO_04703 | BAC0644\|corD\|sp\|Q56017\|APAG_SALTY | 84.8 | 125 | 19 | 0 | 1 | 125 | 1 | 125 | 2.34e-77 | 220 | 100 | BAC0644\|corD\|sp\|Q56017\|APAG_SALTY |
| 10282_chromosome | cpxA | *Phytobacter diazotrophicus* | Pd-PT1 | | NFIPMO_03651 | BAC0532\|cpxA\|tr\|C4WZK5\|C4WZK5_KLEPN | 94.53 | 457 | 25 | 0 | 1 | 457 | 1 | 457 | 0 | 822 | 100 | BAC0532\|cpxA\|tr\|C4WZK5\|C4WZK5_KLEPN |
| 10282_chromosome | cpxR | *Phytobacter diazotrophicus* | Pd-PT1 | | NFIPMO_03650 | BAC0533\|cpxR\|tr\|C4WZK6\|C4WZK6_KLEPN | 96.121 | 232 | 9 | 0 | 1 | 232 | 1 | 232 | 4.62e-155 | 425 | 100 | BAC0533\|cpxR\|tr\|C4WZK6\|C4WZK6_KLEPN |
| 10282_chromosome | cueR/ybbI | *Phytobacter diazotrophicus* | Pd-PT1 | | NFIPMO_00787 | BAC0105\|cueR/ybbI\|sp\|P0A9G4\|CUER_ECO | 84.328 | 134 | 21 | 0 | 1 | 134 | 1 | 134 | 2.71e-86 | 243 | 97 | BAC0105\|cueR/ybbI\|sp\|P0A9G4\|CUER_ECOL |
| 10282_chromosome | cutA | *Phytobacter diazotrophicus* | Pd-PT1 | | NFIPMO_02487 | BAC0113\|cutA\|sp\|P69488\|CUTA_ECOLI | 80.392 | 102 | 20 | 0 | 6 | 107 | 11 | 112 | 8.94e-61 | 177 | 95 | BAC0113\|cutA\|sp\|P69488\|CUTA_ECOLI |
| 10282_chromosome | cutE/lnt | *Phytobacter diazotrophicus* | Pd-PT1 | | NFIPMO_01558 | BAC0115\|cutE/lnt\|sp\|P23930\|LNT_ECOLI | 83.398 | 512 | 85 | 0 | 1 | 512 | 1 | 512 | 0 | 882 | 100 | BAC0115\|cutE/lnt\|sp\|P23930\|LNT_ECOLI |
| 10282_chromosome | dsbA | *Phytobacter diazotrophicus* | Pd-PT1 | | NFIPMO_03711 | BAC0136\|dsbA\|sp\|P0AEG4\|DSBA_ECOLI | 80.769 | 208 | 39 | 1 | 1 | 207 | 1 | 208 | 3,51E-114 | 360 | 100 | BAC0136\|dsbA\|sp\|P0AEG4\|DSBA_ECOLI |
| 10282_chromosome | dsbB | *Phytobacter diazotrophicus* | Pd-PT1 | | NFIPMO_01031 | BAC0137\|dsbB\|sp\|P0A6M2\|DSBB_ECOLI | 82.955 | 176 | 30 | 0 | 1 | 176 | 1 | 176 | 1.18e-112 | 313 | 100 | BAC0137\|dsbB\|sp\|P0A6M2\|DSBB_ECOLI |
| 10282_chromosome | dsbC | *Phytobacter diazotrophicus* | Pd-PT1 | | NFIPMO_01912 | BAC0138\|dsbC\|sp\|P0AEG6\|DSBC_ECOLI | 82.278 | 237 | 41 | 1 | 1 | 237 | 1 | 236 | 5,42E-135 | 412 | 100 | BAC0138\|dsbC\|sp\|P0AEG6\|DSBC_ECOLI |
| 10282_chromosome | emmdR | *Phytobacter diazotrophicus* | Pd-PT1 | | NFIPMO_00030 | BAC0146\|emmdR\|tr\|D5CJ69\|D5CJ69_ENTC | 89.542 | 459 | 48 | 0 | 1 | 459 | 1 | 459 | 0 | 825 | 99 | BAC0146\|emmdR\|tr\|D5CJ69\|D5CJ69_ENTCC |
| 10282_chromosome | emrA | *Phytobacter diazotrophicus* | Pd-PT1 | | NFIPMO_00104 | BAC0147\|emrA\|sp\|P27303\|EMRA_ECOLI | 83.077 | 390 | 66 | 0 | 1 | 390 | 1 | 390 | 0 | 659 | 100 | BAC0147\|emrA\|sp\|P27303\|EMRA_ECOLI |
| 10282_chromosome | emrB | *Phytobacter diazotrophicus* | Pd-PT1 | | NFIPMO_00105 | BAC0148\|emrB\|sp\|P0AEJ0\|EMRB_ECOLI | 94.024 | 502 | 30 | 0 | 1 | 502 | 1 | 502 | 0 | 939 | 98 | BAC0148\|emrB\|sp\|P0AEJ0\|EMRB_ECOLI |

| | | | | | | | | | | | | | | | | | | |
|---|---|---|---|---|---|---|---|---|---|---|---|---|---|---|---|---|---|---|
| 10282_chromosome | emrD | *Phytobacter diazotrophicus* | Pd-PT1 | | NFIPMO_04439 | BAC0149\|emrD\|sp\|P31442\|EMRD_ECOLI | 82.308 | 390 | 69 | 0 | 1 | 390 | 1 | 390 | 0 | 566 | 94 | BAC0149\|emrD\|sp\|P31442\|EMRD_ECOLI |
| 10282_chromosome | emrR | *Phytobacter diazotrophicus* | Pd-PT1 | | NFIPMO_00103 | BAC0559\|emrR\|sp\|P0ACR9\|MPRA_ECOLI | 91.429 | 175 | 15 | 0 | 1 | 175 | 1 | 175 | 1,52E-105 | 335 | 99 | BAC0559\|emrR\|sp\|P0ACR9\|MPRA_ECOLI |
| 10282_chromosome | fabI | *Phytobacter diazotrophicus* | Pd-PT1 | | NFIPMO_02659 | BAC0156\|fabI\|sp\|P0AEK4\|FABI_ECOLI | 93.893 | 262 | 16 | 0 | 1 | 262 | 1 | 262 | 0 | 510 | 100 | BAC0156\|fabI\|sp\|P0AEK4\|FABI_ECOLI |
| 10282_chromosome | fieF/yiip | *Phytobacter diazotrophicus* | Pd-PT1 | | NFIPMO_03648 | BAC0167\|fieF/yiip\|sp\|P69380\|FIEF_ECOLI | 88.356 | 292 | 34 | 0 | 1 | 292 | 1 | 292 | 0 | 516 | 99 | BAC0167\|fieF/yiip\|sp\|P69380\|FIEF_ECOLI |
| 10282_chromosome | glpF | *Phytobacter diazotrophicus* | Pd-PT1 | | NFIPMO_03635 | BAC0181\|glpF\|sp\|P0AER0\|GLPF_ECOLI | 89.362 | 282 | 29 | 1 | 1 | 282 | 1 | 281 | 0 | 515 | 100 | BAC0181\|glpF\|sp\|P0AER0\|GLPF_ECOLI |
| 10282_chromosome | ibpA | *Phytobacter diazotrophicus* | Pd-PT1 | | NFIPMO_04429 | BAC0194\|ibpA\|sp\|P0C054\|IBPA_ECOLI | 94.161 | 137 | 8 | 0 | 1 | 137 | 1 | 137 | 9,34E-80 | 265 | 100 | BAC0194\|ibpA\|sp\|P0C054\|IBPA_ECOLI |
| 10282_chromosome | ibpB | *Phytobacter diazotrophicus* | Pd-PT1 | | NFIPMO_04430 | BAC0195\|ibpB\|sp\|P0C058\|IBPB_ECOLI | 80.986 | 142 | 27 | 0 | 1 | 142 | 1 | 142 | 2,54E-70 | 244 | 100 | BAC0195\|ibpB\|sp\|P0C058\|IBPB_ECOLI |
| 10282_chromosome | iclR | *Phytobacter diazotrophicus* | Pd-PT1 | | NFIPMO_05441 | BAC0196\|iclR\|sp\|P16528\|ICLR_ECOLI | 87.591 | 274 | 34 | 0 | 1 | 274 | 1 | 274 | 0 | 497 | 99 | BAC0196\|iclR\|sp\|P16528\|ICLR_ECOLI |
| 10282_chromosome | kexD | *Phytobacter diazotrophicus* | Pd-PT1 | | NFIPMO_04925 | BAC0492\|kexD\|tr\|A6TA71\|A6TA71_KLEP7 | 85.921 | 1037 | 146 | 0 | 1 | 1037 | 1 | 1037 | 0 | 1835 | 99 | BAC0492\|kexD\|tr\|A6TA71\|A6TA71_KLEP7 |
| 10282_chromosome | kpnE | *Phytobacter diazotrophicus* | Pd-PT1 | | NFIPMO_00431 | BAC0476\|kpnE\|tr\|C4X7Z3\|C4X7Z3_KLEPN | 81.667 | 120 | 22 | 0 | 1 | 120 | 1 | 120 | 1.63e-65 | 189 | 100 | BAC0476\|kpnE\|tr\|C4X7Z3\|C4X7Z3_KLEPN |
| 10282_chromosome | kpnF | *Phytobacter diazotrophicus* | Pd-PT1 | | NFIPMO_00432 | BAC0477\|kpnF\|tr\|C4X7Z4\|C4X7Z4_KLEPN | 83.486 | 109 | 18 | 0 | 1 | 109 | 1 | 109 | 6.4e-63 | 182 | 100 | BAC0477\|kpnF\|tr\|C4X7Z4\|C4X7Z4_KLEPN |
| 10282_chromosome | kpnO | *Phytobacter diazotrophicus* | Pd-PT1 | | NFIPMO_04863 | BAC0529\|kpnO\|tr\|C4XBC3\|C4XBC3_KLEPN | 82.4 | 375 | 54 | 3 | 1 | 373 | 1 | 365 | 0 | 606 | 100 | BAC0529\|kpnO\|tr\|C4XBC3\|C4XBC3_KLEPN |
| 10282_chromosome | marA | *Phytobacter diazotrophicus* | Pd-PT1 | | NFIPMO_02384 | BAC0560\|marA\|sp\|P0ACH5\|MARA_ECOLI | 92.126 | 127 | 10 | 0 | 1 | 127 | 1 | 127 | 2,63E-71 | 245 | 100 | BAC0560\|marA\|sp\|P0ACH5\|MARA_ECOLI |
| 10282_chromosome | marR | *Phytobacter diazotrophicus* | Pd-PT1 | | NFIPMO_02385 | BAC0561\|marR\|sp\|P27245\|MARR_ECOLI | 86.806 | 144 | 19 | 0 | 11 | 154 | 1 | 144 | 8.17e-94 | 263 | 94 | BAC0561\|marR\|sp\|P27245\|MARR_ECOLI |
| 10282_chromosome | mdfA/cmr | *Phytobacter diazotrophicus* | Pd-PT1 | | NFIPMO_02733 | BAC0208\|mdfA/cmr\|sp\|P0AEY8\|MDFA_ECO | 87.286 | 409 | 52 | 0 | 1 | 409 | 1 | 409 | 0 | 716 | 99 | BAC0208\|mdfA/cmr\|sp\|P0AEY8\|MDFA_ECOL |
| 10282_chromosome | mdtB/yegN | *Phytobacter diazotrophicus* | Pd-PT1 | | NFIPMO_01445 | BAC0211\|mdtB/yegN\|sp\|P76398\|MDTB_ECO | 90.192 | 1040 | 102 | 0 | 1 | 1040 | 1 | 1040 | 0 | 1837 | 100 | BAC0211\|mdtB/yegN\|sp\|P76398\|MDTB_ECOL |
| 10282_chromosome | mdtC/yegO | *Phytobacter diazotrophicus* | Pd-PT1 | | NFIPMO_01446 | BAC0212\|mdtC/yegO\|sp\|P76399\|MDTC_ECO | 89.561 | 1025 | 107 | 0 | 1 | 1025 | 1 | 1025 | 0 | 1819 | 100 | BAC0212\|mdtC/yegO\|sp\|P76399\|MDTC_ECO |
| 10282_chromosome | mdtG/yceE | *Phytobacter diazotrophicus* | Pd-PT1 | | NFIPMO_04022 | BAC0215\|mdtG/yceE\|sp\|P25744\|MDTG_ECO | 83.168 | 404 | 68 | 0 | 2 | 405 | 5 | 408 | 0 | 660 | 99 | BAC0215\|mdtG/yceE\|sp\|P25744\|MDTG_ECO |
| 10282_chromosome | mdtK/ydhE | *Phytobacter diazotrophicus* | Pd-PT1 | | NFIPMO_05027 | BAC0218\|mdtK/ydhE\|sp\|P37340\|MDTK_ECO | 89.278 | 457 | 49 | 0 | 1 | 457 | 1 | 457 | 0 | 814 | 100 | BAC0218\|mdtK/ydhE\|sp\|P37340\|MDTK_ECOL |
| 10282_chromosome | mgtA | *Phytobacter diazotrophicus* | Pd-PT1 | | NFIPMO_00201 | BAC0087\|mgtA\|sp\|P0ABB8\|ATMA_ECOLI | 85.128 | 901 | 131 | 1 | 1 | 901 | 1 | 898 | 0 | 1600 | 100 | BAC0087\|mgtA\|sp\|P0ABB8\|ATMA_ECOLI |
| 10282_chromosome | mntH/yfeP | *Phytobacter diazotrophicus* | Pd-PT1 | | NFIPMO_03452 | BAC0251\|mntH/yfeP\|sp\|P0A769\|MNTH_ECO | 90.291 | 412 | 40 | 0 | 1 | 412 | 1 | 412 | 0 | 731 | 100 | BAC0251\|mntH/yfeP\|sp\|P0A769\|MNTH_ECOL |
| 10282_chromosome | mntP/yebN | *Phytobacter diazotrophicus* | Pd-PT1 | | NFIPMO_03867 | BAC0252\|mntP/yebN\|sp\|P76264\|MNTP_ECO | 82.796 | 186 | 32 | 0 | 1 | 186 | 1 | 186 | 2.72e-113 | 316 | 99 | BAC0252\|mntP/yebN\|sp\|P76264\|MNTP_ECO |
| 10282_chromosome | mntR | *Phytobacter diazotrophicus* | Pd-PT1 | | NFIPMO_03297 | BAC0253\|mntR\|sp\|P0A9F1\|MNTR_ECOLI | 89.542 | 153 | 15 | 1 | 1 | 152 | 1 | 153 | 6,73E-81 | 269 | 97 | BAC0253\|mntR\|sp\|P0A9F1\|MNTR_ECOLI |
| 10282_chromosome | modA | *Phytobacter diazotrophicus* | Pd-PT1 | | NFIPMO_03239 | BAC0609\|modA\|sp\|P37329\|MODA_ECOLI | 83.529 | 255 | 42 | 0 | 1 | 255 | 1 | 255 | 6.3e-160 | 439 | 99 | BAC0609\|modA\|sp\|P37329\|MODA_ECOLI |
| 10282_chromosome | modB | *Phytobacter diazotrophicus* | Pd-PT1 | | NFIPMO_03240 | BAC0610\|modB\|sp\|P0AF01\|MODB_ECOLI | 91.703 | 229 | 19 | 0 | 1 | 229 | 1 | 229 | 1.23e-140 | 388 | 100 | BAC0610\|modB\|sp\|P0AF01\|MODB_ECOLI |
| 10282_chromosome | modC | *Phytobacter diazotrophicus* | Pd-PT1 | | NFIPMO_03241 | BAC0611\|modC\|sp\|P09833\|MODC_ECOLI | 85.795 | 352 | 50 | 0 | 1 | 352 | 1 | 352 | 0 | 583 | 100 | BAC0611\|modC\|sp\|P09833\|MODC_ECOLI |
| 10282_chromosome | modE | *Phytobacter diazotrophicus* | Pd-PT1 | | NFIPMO_03236 | BAC0608\|modE\|sp\|P0A9G8\|MODE_ECOLI | 82.061 | 262 | 47 | 0 | 1 | 262 | 1 | 262 | 1.69e-141 | 393 | 100 | BAC0608\|modE\|sp\|P0A9G8\|MODE_ECOLI |
| 10282_chromosome | nfsA | *Phytobacter diazotrophicus* | Pd-PT1 | | NFIPMO_02749 | BAC0540\|nfsA\|sp\|P17117\|NFSA_ECOLI | 81.667 | 240 | 44 | 0 | 1 | 240 | 1 | 240 | 3,13E-128 | 398 | 100 | BAC0540\|nfsA\|sp\|P17117\|NFSA_ECOLI |
| 10282_chromosome | nikA | *Phytobacter diazotrophicus* | Pd-PT1 | | NFIPMO_04553 | BAC0270\|nikA\|sp\|P33590\|NIKA_ECOLI | 80.88 | 523 | 100 | 0 | 1 | 523 | 2 | 524 | 0 | 899 | 100 | BAC0270\|nikA\|sp\|P33590\|NIKA_ECOLI |
| 10282_chromosome | nikB | *Phytobacter diazotrophicus* | Pd-PT1 | | NFIPMO_04552 | BAC0271\|nikB\|sp\|P33591\|NIKB_ECOLI | 84.076 | 314 | 50 | 0 | 1 | 314 | 1 | 314 | 0 | 548 | 100 | BAC0271\|nikB\|sp\|P33591\|NIKB_ECOLI |
| 10282_chromosome | nikC | *Phytobacter diazotrophicus* | Pd-PT1 | | NFIPMO_04551 | BAC0272\|nikC\|sp\|P0AFA9\|NIKC_ECOLI | 84.477 | 277 | 43 | 0 | 1 | 277 | 1 | 277 | 5.59e-163 | 449 | 100 | BAC0272\|nikC\|sp\|P0AFA9\|NIKC_ECOLI |
| 10282_chromosome | nikR | *Phytobacter diazotrophicus* | Pd-PT1 | | NFIPMO_04548 | BAC0275\|nikR\|sp\|P0A6Z6\|NIKR_ECOLI | 81.818 | 132 | 24 | 0 | 1 | 132 | 1 | 132 | 2.55e-68 | 198 | 89 | BAC0275\|nikR\|sp\|P0A6Z6\|NIKR_ECOLI |
| 10282_chromosome | oqxA | *Phytobacter diazotrophicus* | Pd-PT1 | | NFIPMO_02549 | BAC0294\|oqxA\|tr\|Q69HW3\|Q69HW3_ECOL | 90.537 | 391 | 37 | 0 | 1 | 391 | 1 | 391 | 0 | 684 | 100 | BAC0294\|oqxA\|tr\|Q69HW3\|Q69HW3_ECOLX |
| 10282_chromosome | oqxB | *Phytobacter diazotrophicus* | Pd-PT1 | | NFIPMO_02548 | BAC0295\|oqxB\|tr\|Q69HW2\|Q69HW2_ECOL | 96.952 | 1050 | 32 | 0 | 1 | 1050 | 1 | 1050 | 0 | 2056 | 100 | BAC0295\|oqxB\|tr\|Q69HW2\|Q69HW2_ECOLX |
| 10282_chromosome | ostA/lptD | *Phytobacter diazotrophicus* | Pd-PT1 | | NFIPMO_04707 | BAC0296\|ostA/lptD\|sp\|P31554\|LPTD_ECOLI | 82.398 | 784 | 134 | 3 | 9 | 788 | 1 | 784 | 0 | 1366 | 99 | BAC0296\|ostA/lptD\|sp\|P31554\|LPTD_ECOLI |
| 10282_chromosome | oxyRkp | *Phytobacter diazotrophicus* | Pd-PT1 | | NFIPMO_03598 | BAC0536\|oxyRkp\|tr\|C4WZN6\|C4WZN6_KLE | 97.705 | 305 | 7 | 0 | 1 | 305 | 1 | 305 | 0 | 611 | 100 | BAC0536\|oxyRkp\|tr\|C4WZN6\|C4WZN6_KLEP |
| 10282_chromosome | pcoA | *Phytobacter diazotrophicus* | Pd-PT1 | | NFIPMO_00885 | BAC0303\|pcoA\|sp\|Q47452\|PCOA_ECOLX | 100 | 605 | 0 | 0 | 1 | 605 | 1 | 605 | 0 | 1255 | 100 | BAC0303\|pcoA\|sp\|Q47452\|PCOA_ECOLX |
| 10282_chromosome | pcoB | *Phytobacter diazotrophicus* | Pd-PT1 | | NFIPMO_00886 | BAC0304\|pcoB\|sp\|Q47453\|PCOB_ECOLX | 100 | 296 | 0 | 0 | 3 | 298 | 1 | 296 | 0 | 609 | 99 | BAC0304\|pcoB\|sp\|Q47453\|PCOB_ECOLX |
| 10282_chromosome | pcoC | *Phytobacter diazotrophicus* | Pd-PT1 | | NFIPMO_00887 | BAC0305\|pcoC\|sp\|Q47454\|PCOC_ECOLX | 100 | 126 | 0 | 0 | 1 | 126 | 1 | 126 | 1,04E-75 | 256 | 100 | BAC0305\|pcoC\|sp\|Q47454\|PCOC_ECOLX |
| 10282_chromosome | pcoD | *Phytobacter diazotrophicus* | Pd-PT1 | | NFIPMO_00888 | BAC0306\|pcoD\|sp\|Q47455\|PCOD_ECOLX | 99.676 | 309 | 1 | 0 | 1 | 309 | 1 | 309 | 0 | 611 | 100 | BAC0306\|pcoD\|sp\|Q47455\|PCOD_ECOLX |
| 10282_chromosome | pcoE | *Phytobacter diazotrophicus* | Pd-PT1 | | NFIPMO_00891 | BAC0307\|pcoE\|sp\|Q47459\|PCOE_ECOLX | 90.972 | 144 | 13 | 0 | 1 | 144 | 1 | 144 | 1.94e-83 | 237 | 100 | BAC0307\|pcoE\|sp\|Q47459\|PCOE_ECOLX |
| 10282_chromosome | pcoR | *Phytobacter diazotrophicus* | Pd-PT1 | | NFIPMO_00889 | BAC0308\|pcoR\|sp\|Q47456\|PCOR_ECOLX | 99.558 | 226 | 1 | 0 | 1 | 226 | 1 | 226 | 4.31e-167 | 455 | 100 | BAC0308\|pcoR\|sp\|Q47456\|PCOR_ECOLX |
| 10282_chromosome | pcoS | *Phytobacter diazotrophicus* | Pd-PT1 | | NFIPMO_00890 | BAC0309\|pcoS\|sp\|Q47457\|PCOS_ECOLX | 98.712 | 466 | 6 | 0 | 1 | 466 | 1 | 466 | 0 | 945 | 100 | BAC0309\|pcoS\|sp\|Q47457\|PCOS_ECOLX |
| 10282_chromosome | phoB | *Phytobacter diazotrophicus* | Pd-PT1 | | NFIPMO_03941 | BAC0530\|phoB\|tr\|C4X6T6\|C4X6T6_KLEPN | 90.991 | 222 | 20 | 0 | 1 | 222 | 15 | 236 | 3,26E-136 | 417 | 99 | BAC0530\|phoB\|tr\|C4X6T6\|C4X6T6_KLEPN |
| 10282_chromosome | phoR | *Phytobacter diazotrophicus* | Pd-PT1 | | NFIPMO_03942 | BAC0531\|phoR\|tr\|C4X6T5\|C4X6T5_KLEPN | 81.59 | 478 | 87 | 1 | 1 | 477 | 5 | 482 | 0 | 827 | 99 | BAC0531\|phoR\|tr\|C4X6T5\|C4X6T5_KLEPN |
| 10282_chromosome | pitA | *Phytobacter diazotrophicus* | Pd-PT1 | | NFIPMO_00016 | BAC0312\|pitA\|sp\|P0AFJ7\|PITA_ECOLI | 85.972 | 499 | 69 | 1 | 1 | 498 | 1 | 499 | 0 | 844 | 100 | BAC0312\|pitA\|sp\|P0AFJ7\|PITA_ECOLI |
| 10282_chromosome | pstA | *Phytobacter diazotrophicus* | Pd-PT1 | | NFIPMO_04399 | BAC0315\|pstA\|sp\|P07654\|PSTA_ECOLI | 91.525 | 295 | 25 | 0 | 1 | 295 | 1 | 295 | 0 | 544 | 100 | BAC0315\|pstA\|sp\|P07654\|PSTA_ECOLI |
| 10282_chromosome | pstB | *Phytobacter diazotrophicus* | Pd-PT1 | | NFIPMO_04400 | BAC0316\|pstB\|sp\|P0AAH0\|PSTB_ECOLI | 97.276 | 257 | 7 | 0 | 1 | 257 | 1 | 257 | 0 | 526 | 100 | BAC0316\|pstB\|sp\|P0AAH0\|PSTB_ECOLI |
| 10282_chromosome | pstC | *Phytobacter diazotrophicus* | Pd-PT1 | | NFIPMO_04398 | BAC0317\|pstC\|sp\|P0AGH8\|PSTC_ECOLI | 94.984 | 319 | 16 | 0 | 1 | 319 | 1 | 319 | 0 | 594 | 100 | BAC0317\|pstC\|sp\|P0AGH8\|PSTC_ECOLI |
| 10282_chromosome | pstS | *Phytobacter diazotrophicus* | Pd-PT1 | | NFIPMO_04397 | BAC0318\|pstS\|sp\|P0AG82\|PSTS_ECOLI | 87.861 | 346 | 42 | 0 | 1 | 346 | 1 | 346 | 0 | 602 | 100 | BAC0318\|pstS\|sp\|P0AG82\|PSTS_ECOLI |
| 10282_chromosome | rcnR/yohL | *Phytobacter diazotrophicus* | Pd-PT1 | | NFIPMO_02914 | BAC0332\|rcnR/yohL\|sp\|P64530\|RCNR_ECO | 87.778 | 90 | 11 | 0 | 1 | 90 | 1 | 90 | 2,23E-39 | 161 | 100 | BAC0332\|rcnR/yohL\|sp\|P64530\|RCNR_ECOL |
| 10282_chromosome | robA | *Phytobacter diazotrophicus* | Pd-PT1 | | NFIPMO_04630 | BAC0334\|robA\|sp\|P0ACI0\|ROB_ECOLI | 81.315 | 289 | 54 | 0 | 1 | 289 | 1 | 289 | 2,26E-164 | 494 | 100 | BAC0334\|robA\|sp\|P0ACI0\|ROB_ECOLI |
| 10282_chromosome | rpoS | *Phytobacter diazotrophicus* | Pd-PT1 | | NFIPMO_00270 | BAC0335\|rpoS\|sp\|P35540\|RPOS_SHIFL | 98.788 | 330 | 4 | 0 | 1 | 330 | 1 | 330 | 0 | 652 | 100 | BAC0335\|rpoS\|sp\|P35540\|RPOS_SHIFL |
| 10282_chromosome | silA | *Phytobacter diazotrophicus* | Pd-PT1 | | NFIPMO_00878 | BAC0341\|silA\|sp\|Q9ZHC9\|SILA_SALTM | 99.332 | 1048 | 7 | 0 | 1 | 1048 | 1 | 1048 | 0 | 2106 | 100 | BAC0341\|silA\|sp\|Q9ZHC9\|SILA_SALTM |
| 10282_chromosome | silB | *Phytobacter diazotrophicus* | Pd-PT1 | | NFIPMO_00877 | BAC0342\|silB\|sp\|Q9ZHD0\|SILB_SALTM | 96.279 | 430 | 16 | 0 | 1 | 430 | 1 | 430 | 0 | 858 | 100 | BAC0342\|silB\|sp\|Q9ZHD0\|SILB_SALTM |
| 10282_chromosome | silC | *Phytobacter diazotrophicus* | Pd-PT1 | | NFIPMO_00875 | BAC0343\|silC\|sp\|Q9ZHD2\|SILC_SALTM | 96.746 | 461 | 15 | 0 | 1 | 461 | 1 | 461 | 0 | 908 | 100 | BAC0343\|silC\|sp\|Q9ZHD2\|SILC_SALTM |
| 10282_chromosome | silE | *Phytobacter diazotrophicus* | Pd-PT1 | | NFIPMO_00872 | BAC0344\|silE\|sp\|Q9Z4N3\|SILE_SALTM | 80.42 | 143 | 28 | 0 | 1 | 143 | 1 | 143 | 1.19e-84 | 239 | 100 | BAC0344\|silE\|sp\|Q9Z4N3\|SILE_SALTM |
| 10282_chromosome | silF | *Phytobacter diazotrophicus* | Pd-PT1 | | NFIPMO_00876 | tr\|R4WBT7\|R4WBT7_KLEPN | 97.436 | 117 | 3 | 0 | 1 | 117 | 1 | 117 | 1.37e-82 | 232 | 100 | tr\|R4WBT7\|R4WBT7_KLEPN |
| 10282_chromosome | silP | *Phytobacter diazotrophicus* | Pd-PT1 | | NFIPMO_00880 | BAC0346\|silP\|sp\|Q9ZHC7\|SILP_SALTM | 98.157 | 814 | 14 | 1 | 1 | 813 | 11 | 824 | 0 | 1625 | 100 | BAC0346\|silP\|sp\|Q9ZHC7\|SILP_SALTM |
| 10282_chromosome | silR | *Phytobacter diazotrophicus* | Pd-PT1 | | NFIPMO_00874 | BAC0347\|silR\|sp\|Q9ZHD3\|SILR_SALTM | 92.982 | 228 | 14 | 2 | 1 | 226 | 1 | 228 | 1,07E-136 | 419 | 100 | BAC0347\|silR\|sp\|Q9ZHD3\|SILR_SALTM |
| 10282_chromosome | silS | *Phytobacter diazotrophicus* | Pd-PT1 | | NFIPMO_00873 | BAC0348\|silS\|sp\|Q9ZHD4\|SILS_SALTM | 92.713 | 494 | 32 | 3 | 1 | 490 | 1 | 494 | 0 | 922 | 99 | BAC0348\|silS\|sp\|Q9ZHD4\|SILS_SALTM |
| 10282_chromosome | smdA | *Phytobacter diazotrophicus* | Pd-PT1 | | NFIPMO_04141 | BAC0353\|smdA\|tr\|A7VN01\|A7VN01_SERMA | 81.261 | 587 | 110 | 0 | 1 | 587 | 1 | 587 | 0 | 951 | 100 | BAC0353\|smdA\|tr\|A7VN01\|A7VN01_SERMA |
| 10282_chromosome | sodA | *Phytobacter diazotrophicus* | Pd-PT1 | | NFIPMO_03655 | BAC0368\|sodA\|sp\|P00448\|SODM_ECOLI | 97.087 | 206 | 6 | 0 | 1 | 206 | 1 | 206 | 1,32E-136 | 417 | 100 | BAC0368\|sodA\|sp\|P00448\|SODM_ECOLI |
| 10282_chromosome | sodB | *Phytobacter diazotrophicus* | Pd-PT1 | | NFIPMO_05016 | BAC0707\|sodB\|sp\|P0AGD3\|SODF_ECOLI | 90.674 | 193 | 18 | 0 | 1 | 193 | 1 | 193 | 2,05E-117 | 367 | 100 | BAC0707\|sodB\|sp\|P0AGD3\|SODF_ECOLI |
| 10282_chromosome | soxR | *Phytobacter diazotrophicus* | Pd-PT1 | | NFIPMO_05379 | BAC0370\|soxR\|sp\|P0ACS2\|SOXR_ECOLI | 88.816 | 152 | 17 | 0 | 1 | 152 | 1 | 152 | 7,89E-86 | 281 | 100 | BAC0370\|soxR\|sp\|P0ACS2\|SOXR_ECOLI |
| 10282_chromosome | soxS | *Phytobacter diazotrophicus* | Pd-PT1 | | NFIPMO_05380 | BAC0371\|soxS\|sp\|P0A9E2\|SOXS_ECOLI | 90.476 | 105 | 10 | 0 | 1 | 105 | 1 | 105 | 3.8e-69 | 197 | 98 | BAC0371\|soxS\|sp\|P0A9E2\|SOXS_ECOLI |
| 10282_chromosome | sugE | *Phytobacter diazotrophicus* | Pd-PT1 | | NFIPMO_02472 | BAC0378\|sugE\|sp\|P69937\|SUGE_ECOLI | 87.5 | 104 | 13 | 0 | 1 | 104 | 1 | 104 | 3.32e-59 | 172 | 99 | BAC0378\|sugE\|sp\|P69937\|SUGE_ECOLI |
| 10282_chromosome | tolC | *Phytobacter diazotrophicus* | Pd-PT1 | | NFIPMO_02171 | BAC0393\|tolC\|sp\|P02930\|TOLC_ECOLI | 86.57 | 484 | 61 | 2 | 1 | 480 | 1 | 484 | 0 | 825 | 99 | BAC0393\|tolC\|sp\|P02930\|TOLC_ECOLI |
| 10282_chromosome | ychH | *Phytobacter diazotrophicus* | Pd-PT1 | | NFIPMO_03495 | BAC0434\|ychH\|sp\|P0AB49\|YCHH_ECOLI | 88.043 | 92 | 10 | 1 | 1 | 91 | 1 | 92 | 9,57E-32 | 140 | 100 | BAC0434\|ychH\|sp\|P0AB49\|YCHH_ECOLI |
| 10282_chromosome | yieF | *Phytobacter diazotrophicus* | Pd-PT1 | | NFIPMO_04407 | BAC0541\|yieF\|sp\|P0AGE6\|YIEF_ECOLI | 86.631 | 187 | 25 | 0 | 1 | 187 | 1 | 187 | 2.32e-122 | 338 | 99 | BAC0541\|yieF\|sp\|P0AGE6\|YIEF_ECOLI |
| 10282_chromosome | zntR/yhdM | *Phytobacter diazotrophicus* | Pd-PT1 | | NFIPMO_03341 | BAC0462\|zntR/yhdM\|sp\|P0ACS5\|ZNTR_ECO | 86.861 | 137 | 18 | 0 | 1 | 137 | 1 | 137 | 9.85e-90 | 252 | 99 | BAC0462\|zntR/yhdM\|sp\|P0ACS5\|ZNTR_ECO |
| 10282_chromosome | znuB/yebI | *Phytobacter diazotrophicus* | Pd-PT1 | | NFIPMO_03822 | BAC0464\|znuB/yebI\|sp\|P39832\|ZNUB_ECOL | 93.103 | 261 | 18 | 0 | 1 | 261 | 1 | 261 | 2,35E-158 | 476 | 100 | BAC0464\|znuB/yebI\|sp\|P39832\|ZNUB_ECOLI |
| 10282_chromosome | znuC/yebM | *Phytobacter diazotrophicus* | Pd-PT1 | | NFIPMO_03823 | BAC0465\|znuC/yebM\|sp\|P0A9X1\|ZNUC_EC | 88 | 250 | 30 | 0 | 1 | 250 | 1 | 250 | 2,53E-148 | 450 | 99 | BAC0465\|znuC/yebM\|sp\|P0A9X1\|ZNUC_ECO |
| 10282_chromosome | zraR/hydH | *Phytobacter diazotrophicus* | Pd-PT1 | | NFIPMO_02590 | BAC0467\|zraR/hydH\|sp\|P14375\|ZRAR_ECO | 83.296 | 443 | 72 | 1 | 1 | 443 | 1 | 441 | 0 | 745 | 100 | BAC0467\|zraR/hydH\|sp\|P14375\|ZRAR_ECOL |
| 10282_chromosome | zupT/ygiE | *Phytobacter diazotrophicus* | Pd-PT1 | | NFIPMO_02167 | BAC0469\|zupT/ygiE\|sp\|P0A8H3\|ZUPT_ECO | 88.803 | 259 | 27 | 1 | 1 | 259 | 1 | 257 | 9,00E-142 | 431 | 100 | BAC0469\|zupT/ygiE\|sp\|P0A8H3\|ZUPT_ECOL |
| 10282_chromosome | zur/yjbK | *Phytobacter diazotrophicus* | Pd-PT1 | | NFIPMO_05400 | BAC0470\|zur/yjbK\|sp\|P0AC51\|ZUR_ECOLI | 88.304 | 171 | 20 | 0 | 1 | 171 | 1 | 171 | 2.17e-114 | 317 | 100 | BAC0470\|zur/yjbK\|sp\|P0AC51\|ZUR_ECOLI |
| 10295_plasmid_0 | merA | *Phytobacter diazotrophicus* | Pd-PT1 | 1 | LNCHDP_0088 | sp\|P94702\|MERA_ENTAG | 99.465 | 561 | 3 | 0 | 1 | 561 | 1 | 561 | 0 | 1131 | 100 | sp\|P94702\|MERA_ENTAG |
| 10295_plasmid_0 | merC | *Phytobacter diazotrophicus* | Pd-PT1 | 1 | LNCHDP_0089 | BAC0664\|merC\|tr\|O66048\|O66048_PSEST | 80.142 | 141 | 28 | 0 | 1 | 141 | 1 | 141 | 2,01E-63 | 226 | 100 | BAC0664\|merC\|tr\|O66048\|O66048_PSEST |
| 10295_plasmid_0 | merD | *Phytobacter diazotrophicus* | Pd-PT1 | 1 | LNCHDP_0087 | sp\|P0A2Q7\|MERD_ENTAG | 100 | 121 | 0 | 0 | 1 | 121 | 1 | 121 | 1.72e-83 | 235 | 100 | sp\|P0A2Q7\|MERD_ENTAG |
| 10295_plasmid_0 | merE | *Phytobacter diazotrophicus* | Pd-PT1 | 1 | LNCHDP_0086 | BAC0672\|merE\|tr\|Q79BE4\|Q79BE4_PSEST | 96.154 | 78 | 3 | 0 | 1 | 78 | 1 | 78 | 2,00E-51 | 150 | 100 | BAC0672\|merE\|tr\|Q79BE4\|Q79BE4_PSEST |
| 10295_plasmid_0 | merP | *Phytobacter diazotrophicus* | Pd-PT1 | 1 | LNCHDP_0090 | sp\|P0A218\|MERP_ENTCL | 100 | 91 | 0 | 0 | 1 | 91 | 1 | 91 | 9,90E-49 | 182 | 100 | sp\|P0A218\|MERP_ENTCL |
| 10295_plasmid_0 | merR | *Phytobacter diazotrophicus* | Pd-PT1 | 1 | LNCHDP_0092 | BAC0689\|merR\|tr\|Q934S8\|Q934S8_THIFE | 88.742 | 151 | 17 | 0 | 1 | 151 | 1 | 151 | 1.76e-98 | 275 | 100 | BAC0689\|merR\|tr\|Q934S8\|Q934S8_THIFE |
| 10295_plasmid_0 | merT | *Phytobacter diazotrophicus* | Pd-PT1 | 1 | LNCHDP_0091 | sp\|P94700\|MERT_ENTAG | 100 | 120 | 0 | 0 | 2 | 121 | 7 | 126 | 2.75e-84 | 237 | 99 | sp\|P94700\|MERT_ENTAG |
| 10295_plasmid_0 | qacEdelta1 | *Phytobacter diazotrophicus* | Pd-PT1 | 1 | LNCHDP_0066 | BAC0323\|qacEdelta1\|tr\|Q7BQY4\|Q7BQY4_P | 100 | 115 | 0 | 0 | 1 | 115 | 1 | 115 | 2,07E-61 | 219 | 100 | BAC0323\|qacEdelta1\|tr\|Q7BQY4\|Q7BQY4_PS |
| 10295_chromosome | acrA | *Phytobacter diazotrophicus* | Pd-PT1 | | CMLLFB_04622 | BAC0005\|acrA\|sp\|P0AE06\|ACRA_ECOLI | 84.171 | 398 | 62 | 1 | 1 | 398 | 1 | 397 | 0 | 642 | 100 | BAC0005\|acrA\|sp\|P0AE06\|ACRA_ECOLI |
| 10295_chromosome | acrB | *Phytobacter diazotrophicus* | Pd-PT1 | | CMLLFB_04621 | BAC0006\|acrB\|sp\|P31224\|ACRB_ECOLI | 89.228 | 1049 | 113 | 0 | 1 | 1049 | 1 | 1049 | 0 | 1907 | 100 | BAC0006\|acrB\|sp\|P31224\|ACRB_ECOLI |
| 10295_chromosome | acrD | *Phytobacter diazotrophicus* | Pd-PT1 | | CMLLFB_01445 | BAC0563\|acrD\|tr\|Q8ZN77\|Q8ZN77_SALTY | 90.725 | 1035 | 96 | 0 | 1 | 1035 | 1 | 1035 | 0 | 1945 | 99 | BAC0563\|acrD\|tr\|Q8ZN77\|Q8ZN77_SALTY |
| 10295_chromosome | actP/yjcG | *Phytobacter diazotrophicus* | Pd-PT1 | | CMLLFB_03933 | BAC0564\|actP/yjcG\|sp\|P32705\|ACTP_ECOL | 90.71 | 549 | 51 | 0 | 1 | 549 | 1 | 549 | 0 | 1009 | 100 | BAC0564\|actP/yjcG\|sp\|P32705\|ACTP_ECOLI |
| 10295_chromosome | arsB | *Phytobacter diazotrophicus* | Pd-PT1 | | CMLLFB_02946 | BAC0577\|arsB\|sp\|P74985\|ARSB_YEREN | 90.443 | 429 | 41 | 0 | 1 | 429 | 1 | 429 | 0 | 769 | 100 | BAC0577\|arsB\|sp\|P74985\|ARSB_YEREN |
| 10295_chromosome | arsC | *Phytobacter diazotrophicus* | Pd-PT1 | | CMLLFB_02947 | BAC0584\|arsC\|sp\|O50595\|ARSC_ACIMA | 83.688 | 141 | 23 | 0 | 1 | 141 | 1 | 141 | 3,01E-75 | 256 | 100 | BAC0584\|arsC\|sp\|O50595\|ARSC_ACIMA |
| 10295_chromosome | arsC | *Phytobacter diazotrophicus* | Pd-PT1 | | CMLLFB_05390 | BAC0584\|arsC\|sp\|O50595\|ARSC_ACIMA | 92.199 | 141 | 11 | 0 | 1 | 141 | 1 | 141 | 3,26E-80 | 269 | 100 | BAC0584\|arsC\|sp\|O50595\|ARSC_ACIMA |

| | | | | | | | | | | | | | | | | | |
|---|---|---|---|---|---|---|---|---|---|---|---|---|---|---|---|---|---|
| 10295_chromosome | arsH | *Phytobacter diazotrophicus* | Pd-PT1 | CMLLFB_02944 | BAC0034\|arsH\|tr\|E8PS81\|E8PS81_YERPE | 92.241 | 232 | 18 | 0 | 1 | 232 | 1 | 232 | 7,10E-150 | 450 | 100 | BAC0034\|arsH\|tr\|E8PS81\|E8PS81_YERPE |
| 10295_chromosome | arsR | *Phytobacter diazotrophicus* | Pd-PT1 | CMLLFB_02945 | BAC0588\|arsR\|tr\|P74986\|P74986_YEREN | 82.178 | 101 | 17 | 1 | 1 | 100 | 1 | 101 | 9.43e-59 | 172 | 94 | BAC0588\|arsR\|tr\|P74986\|P74986_YEREN |
| 10295_chromosome | baeR | *Phytobacter diazotrophicus* | Pd-PT1 | CMLLFB_00798 | BAC0039\|baeR\|sp\|P69228\|BAER_ECOLI | 93.75 | 240 | 15 | 0 | 1 | 240 | 1 | 240 | 7,63E-154 | 461 | 100 | BAC0039\|baeR\|sp\|P69228\|BAER_ECOLI |
| 10295_chromosome | bcr | *Phytobacter diazotrophicus* | Pd-PT1 | CMLLFB_03354 | BAC0041\|bcr\|sp\|P28246\|BCR_ECOLI | 85.859 | 396 | 56 | 0 | 1 | 396 | 1 | 396 | 0 | 662 | 99 | BAC0041\|bcr\|sp\|P28246\|BCR_ECOLI |
| 10295_chromosome | bhsA/ycfR/com | *Phytobacter diazotrophicus* | Pd-PT1 | CMLLFB_01031 | BAC0049\|bhsA/ycfR/comC\|sp\|P0AB40\|BHSA | 81.176 | 85 | 16 | 0 | 1 | 85 | 1 | 85 | 2,21E-31 | 141 | 100 | BAC0049\|bhsA/ycfR/comC\|sp\|P0AB40\|BHSA_ |
| 10295_chromosome | copA | *Phytobacter diazotrophicus* | Pd-PT1 | CMLLFB_02275 | BAC0725\|copA\|sp\|Q59385\|COPA_ECOLI | 85.252 | 834 | 122 | 1 | 1 | 833 | 1 | 834 | 0 | 1394 | 100 | BAC0725\|copA\|sp\|Q59385\|COPA_ECOLI |
| 10295_chromosome | corA | *Phytobacter diazotrophicus* | Pd-PT1 | CMLLFB_02740 | BAC0641\|corA\|sp\|P0A2R8\|CORA_SALTY | 95.253 | 316 | 15 | 0 | 1 | 316 | 1 | 316 | 0 | 616 | 100 | BAC0641\|corA\|sp\|P0A2R8\|CORA_SALTY |
| 10295_chromosome | corC | *Phytobacter diazotrophicus* | Pd-PT1 | CMLLFB_02524 | BAC0088\|corC\|sp\|P0A2L3\|CORC_SALTY | 93.836 | 292 | 17 | 1 | 1 | 291 | 1 | 292 | 0 | 529 | 100 | BAC0088\|corC\|sp\|P0A2L3\|CORC_SALTY |
| 10295_chromosome | corD | *Phytobacter diazotrophicus* | Pd-PT1 | CMLLFB_03112 | BAC0644\|corD\|sp\|Q56017\|APAG_SALTY | 84.8 | 125 | 19 | 0 | 1 | 125 | 1 | 125 | 2.34e-77 | 220 | 100 | BAC0644\|corD\|sp\|Q56017\|APAG_SALTY |
| 10295_chromosome | cpxA | *Phytobacter diazotrophicus* | Pd-PT1 | CMLLFB_04374 | BAC0532\|cpxA\|tr\|C4WZK5\|C4WZK5_KLEPN | 94.53 | 457 | 25 | 0 | 1 | 457 | 1 | 457 | 0 | 822 | 100 | BAC0532\|cpxA\|tr\|C4WZK5\|C4WZK5_KLEPN |
| 10295_chromosome | cpxR | *Phytobacter diazotrophicus* | Pd-PT1 | CMLLFB_04373 | BAC0533\|cpxR\|tr\|C4WZK6\|C4WZK6_KLEPN | 96.121 | 232 | 9 | 0 | 1 | 232 | 1 | 232 | 4.62e-155 | 425 | 100 | BAC0533\|cpxR\|tr\|C4WZK6\|C4WZK6_KLEPN |
| 10295_chromosome | cueR/ybbI | *Phytobacter diazotrophicus* | Pd-PT1 | CMLLFB_02317 | BAC0105\|cueR/ybbI\|sp\|P0A9G4\|CUER_ECO | 84.328 | 134 | 21 | 0 | 1 | 134 | 1 | 134 | 2.71e-86 | 243 | 97 | BAC0105\|cueR/ybbI\|sp\|P0A9G4\|CUER_ECOI |
| 10295_chromosome | cutA | *Phytobacter diazotrophicus* | Pd-PT1 | CMLLFB_04896 | BAC0113\|cutA\|sp\|P69488\|CUTA_ECOLI | 80.392 | 102 | 20 | 0 | 6 | 107 | 11 | 112 | 8.94e-61 | 177 | 95 | BAC0113\|cutA\|sp\|P69488\|CUTA_ECOLI |
| 10295_chromosome | cutE/lnt | *Phytobacter diazotrophicus* | Pd-PT1 | CMLLFB_02525 | BAC0115\|cutE/lnt\|sp\|P23930\|LNT_ECOLI | 83.398 | 512 | 85 | 0 | 1 | 512 | 1 | 512 | 0 | 882 | 100 | BAC0115\|cutE/lnt\|sp\|P23930\|LNT_ECOLI |
| 10295_chromosome | dsbA | *Phytobacter diazotrophicus* | Pd-PT1 | CMLLFB_04434 | BAC0136\|dsbA\|sp\|P0AEG4\|DSBA_ECOLI | 80.769 | 208 | 39 | 1 | 1 | 207 | 1 | 208 | 3,51E-114 | 360 | 100 | BAC0136\|dsbA\|sp\|P0AEG4\|DSBA_ECOLI |
| 10295_chromosome | dsbB | *Phytobacter diazotrophicus* | Pd-PT1 | CMLLFB_05069 | BAC0137\|dsbB\|sp\|P0A6M2\|DSBB_ECOLI | 82.955 | 176 | 30 | 0 | 1 | 176 | 1 | 176 | 1.18e-112 | 313 | 100 | BAC0137\|dsbB\|sp\|P0A6M2\|DSBB_ECOLI |
| 10295_chromosome | dsbC | *Phytobacter diazotrophicus* | Pd-PT1 | CMLLFB_05192 | BAC0138\|dsbC\|sp\|P0AEG6\|DSBC_ECOLI | 82.278 | 237 | 41 | 1 | 1 | 237 | 1 | 236 | 5,42E-135 | 412 | 100 | BAC0138\|dsbC\|sp\|P0AEG6\|DSBC_ECOLI |
| 10295_chromosome | emmdR | *Phytobacter diazotrophicus* | Pd-PT1 | CMLLFB_04723 | BAC0146\|emmdR\|tr\|D5CJ69\|D5CJ69_ENTC | 89.542 | 459 | 48 | 0 | 1 | 459 | 1 | 459 | 0 | 825 | 99 | BAC0146\|emmdR\|tr\|D5CJ69\|D5CJ69_ENTCC |
| 10295_chromosome | emrA | *Phytobacter diazotrophicus* | Pd-PT1 | CMLLFB_03398 | BAC0147\|emrA\|sp\|P27303\|EMRA_ECOLI | 83.077 | 390 | 66 | 0 | 1 | 390 | 1 | 390 | 0 | 659 | 100 | BAC0147\|emrA\|sp\|P27303\|EMRA_ECOLI |
| 10295_chromosome | emrB | *Phytobacter diazotrophicus* | Pd-PT1 | CMLLFB_03397 | BAC0148\|emrB\|sp\|P0AEJ0\|EMRB_ECOLI | 94.024 | 502 | 30 | 0 | 1 | 502 | 1 | 502 | 0 | 939 | 98 | BAC0148\|emrB\|sp\|P0AEJ0\|EMRB_ECOLI |
| 10295_chromosome | emrD | *Phytobacter diazotrophicus* | Pd-PT1 | CMLLFB_01724 | BAC0149\|emrD\|sp\|P31442\|EMRD_ECOLI | 82.308 | 390 | 69 | 0 | 1 | 390 | 1 | 390 | 0 | 566 | 94 | BAC0149\|emrD\|sp\|P31442\|EMRD_ECOLI |
| 10295_chromosome | emrR | *Phytobacter diazotrophicus* | Pd-PT1 | CMLLFB_03399 | BAC0559\|emrR\|sp\|P0ACR9\|MPRA_ECOLI | 91.429 | 175 | 15 | 0 | 1 | 175 | 1 | 175 | 1,52E-105 | 335 | 99 | BAC0559\|emrR\|sp\|P0ACR9\|MPRA_ECOLI |
| 10295_chromosome | fabI | *Phytobacter diazotrophicus* | Pd-PT1 | CMLLFB_01574 | BAC0156\|fabI\|sp\|P0AEK4\|FABI_ECOLI | 93.893 | 262 | 16 | 0 | 1 | 262 | 1 | 262 | 0 | 510 | 100 | BAC0156\|fabI\|sp\|P0AEK4\|FABI_ECOLI |
| 10295_chromosome | fieF/yiip | *Phytobacter diazotrophicus* | Pd-PT1 | CMLLFB_04371 | BAC0167\|fieF/yiip\|sp\|P69380\|FIEF_ECOLI | 88.356 | 292 | 34 | 0 | 1 | 292 | 1 | 292 | 0 | 516 | 99 | BAC0167\|fieF/yiip\|sp\|P69380\|FIEF_ECOLI |
| 10295_chromosome | glpF | *Phytobacter diazotrophicus* | Pd-PT1 | CMLLFB_04358 | BAC0181\|glpF\|sp\|P0AER0\|GLPF_ECOLI | 89.362 | 282 | 29 | 1 | 1 | 282 | 1 | 281 | 0 | 515 | 100 | BAC0181\|glpF\|sp\|P0AER0\|GLPF_ECOLI |
| 10295_chromosome | ibpA | *Phytobacter diazotrophicus* | Pd-PT1 | CMLLFB_01734 | BAC0194\|ibpA\|sp\|P0C054\|IBPA_ECOLI | 94.161 | 137 | 8 | 0 | 1 | 137 | 1 | 137 | 9,34E-80 | 265 | 100 | BAC0194\|ibpA\|sp\|P0C054\|IBPA_ECOLI |
| 10295_chromosome | ibpB | *Phytobacter diazotrophicus* | Pd-PT1 | CMLLFB_01733 | BAC0195\|ibpB\|sp\|P0C058\|IBPB_ECOLI | 80.986 | 142 | 27 | 0 | 1 | 142 | 1 | 142 | 2,54E-70 | 244 | 100 | BAC0195\|ibpB\|sp\|P0C058\|IBPB_ECOLI |
| 10295_chromosome | iclR | *Phytobacter diazotrophicus* | Pd-PT1 | CMLLFB_04005 | BAC0196\|iclR\|sp\|P16528\|ICLR_ECOLI | 87.591 | 274 | 34 | 0 | 1 | 274 | 1 | 274 | 0 | 497 | 99 | BAC0196\|iclR\|sp\|P16528\|ICLR_ECOLI |
| 10295_chromosome | kexD | *Phytobacter diazotrophicus* | Pd-PT1 | CMLLFB_00112 | BAC0492\|kexD\|tr\|A6TA71\|A6TA71_KLEP7 | 85.921 | 1037 | 146 | 0 | 1 | 1037 | 1 | 1037 | 0 | 1835 | 99 | BAC0492\|kexD\|tr\|A6TA71\|A6TA71_KLEP7 |
| 10295_chromosome | kpnE | *Phytobacter diazotrophicus* | Pd-PT1 | CMLLFB_05370 | BAC0476\|kpnE\|tr\|C4X7Z3\|C4X7Z3_KLEPN | 81.667 | 120 | 22 | 0 | 1 | 120 | 1 | 120 | 1.63e-65 | 189 | 100 | BAC0476\|kpnE\|tr\|C4X7Z3\|C4X7Z3_KLEPN |
| 10295_chromosome | kpnF | *Phytobacter diazotrophicus* | Pd-PT1 | CMLLFB_05369 | BAC0477\|kpnF\|tr\|C4X7Z4\|C4X7Z4_KLEPN | 83.486 | 109 | 18 | 0 | 1 | 109 | 1 | 109 | 6.4e-63 | 182 | 100 | BAC0477\|kpnF\|tr\|C4X7Z4\|C4X7Z4_KLEPN |
| 10295_chromosome | kpnO | *Phytobacter diazotrophicus* | Pd-PT1 | CMLLFB_03335 | BAC0529\|kpnO\|tr\|C4XBC3\|C4XBC3_KLEPN | 82.4 | 375 | 54 | 3 | 1 | 373 | 1 | 365 | 0 | 606 | 100 | BAC0529\|kpnO\|tr\|C4XBC3\|C4XBC3_KLEPN |
| 10295_chromosome | marA | *Phytobacter diazotrophicus* | Pd-PT1 | CMLLFB_01200 | BAC0560\|marA\|sp\|P0ACH5\|MARA_ECOLI | 92.126 | 127 | 10 | 0 | 1 | 127 | 1 | 127 | 2,63E-71 | 245 | 100 | BAC0560\|marA\|sp\|P0ACH5\|MARA_ECOLI |
| 10295_chromosome | marR | *Phytobacter diazotrophicus* | Pd-PT1 | CMLLFB_01201 | BAC0561\|marR\|sp\|P27245\|MARR_ECOLI | 86.806 | 144 | 19 | 0 | 11 | 154 | 1 | 144 | 8.17e-94 | 263 | 94 | BAC0561\|marR\|sp\|P27245\|MARR_ECOLI |
| 10295_chromosome | mdfA/cmr | *Phytobacter diazotrophicus* | Pd-PT1 | CMLLFB_00914 | BAC0208\|mdfA/cmr\|sp\|P0AEY8\|MDFA_ECO | 87.286 | 409 | 52 | 0 | 1 | 409 | 1 | 409 | 0 | 716 | 99 | BAC0208\|mdfA/cmr\|sp\|P0AEY8\|MDFA_ECOL |
| 10295_chromosome | mdtB/yegN | *Phytobacter diazotrophicus* | Pd-PT1 | CMLLFB_00794 | BAC0211\|mdtB/yegN\|sp\|P76398\|MDTB_ECO | 90.192 | 1040 | 102 | 0 | 1 | 1040 | 1 | 1040 | 0 | 1837 | 100 | BAC0211\|mdtB/yegN\|sp\|P76398\|MDTB_ECOI |
| 10295_chromosome | mdtC/yegO | *Phytobacter diazotrophicus* | Pd-PT1 | CMLLFB_00795 | BAC0212\|mdtC/yegO\|sp\|P76399\|MDTC_EC | 89.561 | 1025 | 107 | 0 | 1 | 1025 | 1 | 1025 | 0 | 1819 | 100 | BAC0212\|mdtC/yegO\|sp\|P76399\|MDTC_ECO |
| 10295_chromosome | mdtG/yceE | *Phytobacter diazotrophicus* | Pd-PT1 | CMLLFB_01094 | BAC0215\|mdtG/yceE\|sp\|P25744\|MDTG_EC | 83.168 | 404 | 68 | 0 | 2 | 405 | 5 | 408 | 0 | 660 | 99 | BAC0215\|mdtG/yceE\|sp\|P25744\|MDTG_ECO |
| 10295_chromosome | mdtK/ydhE | *Phytobacter diazotrophicus* | Pd-PT1 | CMLLFB_00214 | BAC0218\|mdtK/ydhE\|sp\|P37340\|MDTK_ECO | 89.278 | 457 | 49 | 0 | 1 | 457 | 1 | 457 | 0 | 814 | 100 | BAC0218\|mdtK/ydhE\|sp\|P37340\|MDTK_ECO |
| 10295_chromosome | mgtA | *Phytobacter diazotrophicus* | Pd-PT1 | CMLLFB_05563 | BAC0087\|mgtA\|sp\|P0ABB8\|ATMA_ECOLI | 85.128 | 901 | 131 | 1 | 1 | 901 | 1 | 898 | 0 | 1600 | 100 | BAC0087\|mgtA\|sp\|P0ABB8\|ATMA_ECOLI |
| 10295_chromosome | mntH/yfeP | *Phytobacter diazotrophicus* | Pd-PT1 | CMLLFB_02513 | BAC0251\|mntH/yfeP\|sp\|P0A769\|MNTH_ECO | 90.291 | 412 | 40 | 0 | 1 | 412 | 1 | 412 | 0 | 731 | 100 | BAC0251\|mntH/yfeP\|sp\|P0A769\|MNTH_ECOI |
| 10295_chromosome | mntP/yebN | *Phytobacter diazotrophicus* | Pd-PT1 | CMLLFB_04249 | BAC0252\|mntP/yebN\|sp\|P76264\|MNTP_ECO | 82.796 | 186 | 32 | 0 | 1 | 186 | 1 | 186 | 2.72e-113 | 316 | 99 | BAC0252\|mntP/yebN\|sp\|P76264\|MNTP_ECO |
| 10295_chromosome | mntR | *Phytobacter diazotrophicus* | Pd-PT1 | CMLLFB_03853 | BAC0253\|mntR\|sp\|P0A9F1\|MNTR_ECOLI | 89.542 | 153 | 15 | 1 | 1 | 152 | 1 | 153 | 6,73E-81 | 269 | 97 | BAC0253\|mntR\|sp\|P0A9F1\|MNTR_ECOLI |
| 10295_chromosome | modA | *Phytobacter diazotrophicus* | Pd-PT1 | CMLLFB_03795 | BAC0609\|modA\|sp\|P37329\|MODA_ECOLI | 83.529 | 255 | 42 | 0 | 1 | 255 | 1 | 255 | 6.3e-160 | 439 | 99 | BAC0609\|modA\|sp\|P37329\|MODA_ECOLI |
| 10295_chromosome | modB | *Phytobacter diazotrophicus* | Pd-PT1 | CMLLFB_03796 | BAC0610\|modB\|sp\|P0AF01\|MODB_ECOLI | 91.703 | 229 | 19 | 0 | 1 | 229 | 1 | 229 | 1.23e-140 | 388 | 100 | BAC0610\|modB\|sp\|P0AF01\|MODB_ECOLI |
| 10295_chromosome | modC | *Phytobacter diazotrophicus* | Pd-PT1 | CMLLFB_03797 | BAC0611\|modC\|sp\|P09833\|MODC_ECOLI | 85.795 | 352 | 50 | 0 | 1 | 352 | 1 | 352 | 0 | 583 | 100 | BAC0611\|modC\|sp\|P09833\|MODC_ECOLI |
| 10295_chromosome | modE | *Phytobacter diazotrophicus* | Pd-PT1 | CMLLFB_03792 | BAC0608\|modE\|sp\|P0A9G8\|MODE_ECOLI | 82.061 | 262 | 47 | 0 | 1 | 262 | 1 | 262 | 1.69e-141 | 393 | 100 | BAC0608\|modE\|sp\|P0A9G8\|MODE_ECOLI |
| 10295_chromosome | nfsA | *Phytobacter diazotrophicus* | Pd-PT1 | CMLLFB_00898 | BAC0540\|nfsA\|sp\|P17117\|NFSA_ECOLI | 81.667 | 240 | 44 | 0 | 1 | 240 | 1 | 240 | 3,13E-128 | 398 | 100 | BAC0540\|nfsA\|sp\|P17117\|NFSA_ECOLI |
| 10295_chromosome | nikA | *Phytobacter diazotrophicus* | Pd-PT1 | CMLLFB_00510 | BAC0270\|nikA\|sp\|P33590\|NIKA_ECOLI | 80.88 | 523 | 100 | 0 | 1 | 523 | 2 | 524 | 0 | 899 | 100 | BAC0270\|nikA\|sp\|P33590\|NIKA_ECOLI |
| 10295_chromosome | nikB | *Phytobacter diazotrophicus* | Pd-PT1 | CMLLFB_00509 | BAC0271\|nikB\|sp\|P33591\|NIKB_ECOLI | 84.076 | 314 | 50 | 0 | 1 | 314 | 1 | 314 | 0 | 548 | 100 | BAC0271\|nikB\|sp\|P33591\|NIKB_ECOLI |
| 10295_chromosome | nikC | *Phytobacter diazotrophicus* | Pd-PT1 | CMLLFB_00508 | BAC0272\|nikC\|sp\|P0AFA9\|NIKC_ECOLI | 84.477 | 277 | 43 | 0 | 1 | 277 | 1 | 277 | 5.59e-163 | 449 | 100 | BAC0272\|nikC\|sp\|P0AFA9\|NIKC_ECOLI |
| 10295_chromosome | nikR | *Phytobacter diazotrophicus* | Pd-PT1 | CMLLFB_00505 | BAC0275\|nikR\|sp\|P0A6Z6\|NIKR_ECOLI | 81.818 | 132 | 24 | 0 | 1 | 132 | 1 | 132 | 2.55e-68 | 198 | 89 | BAC0275\|nikR\|sp\|P0A6Z6\|NIKR_ECOLI |
| 10295_chromosome | oqxA | *Phytobacter diazotrophicus* | Pd-PT1 | CMLLFB_03631 | BAC0294\|oqxA\|tr\|Q69HW3\|Q69HW3_ECOL | 90.537 | 391 | 37 | 0 | 1 | 391 | 1 | 391 | 0 | 684 | 100 | BAC0294\|oqxA\|tr\|Q69HW3\|Q69HW3_ECOLX |
| 10295_chromosome | oqxB | *Phytobacter diazotrophicus* | Pd-PT1 | CMLLFB_03630 | BAC0295\|oqxB\|tr\|Q69HW2\|Q69HW2_ECOL | 96.952 | 1050 | 32 | 0 | 1 | 1050 | 1 | 1050 | 0 | 2056 | 100 | BAC0295\|oqxB\|tr\|Q69HW2\|Q69HW2_ECOLX |
| 10295_chromosome | ostA/lptD | *Phytobacter diazotrophicus* | Pd-PT1 | CMLLFB_03116 | BAC0296\|ostA/lptD\|sp\|P31554\|LPTD_ECOLI | 82.398 | 784 | 134 | 3 | 9 | 788 | 1 | 784 | 0 | 1366 | 99 | BAC0296\|ostA/lptD\|sp\|P31554\|LPTD_ECOLI |
| 10295_chromosome | oxyRkp | *Phytobacter diazotrophicus* | Pd-PT1 | CMLLFB_04321 | BAC0536\|oxyRkp\|tr\|C4WZN6\|C4WZN6_KLE | 97.705 | 305 | 7 | 0 | 1 | 305 | 1 | 305 | 0 | 611 | 100 | BAC0536\|oxyRkp\|tr\|C4WZN6\|C4WZN6_KLEP |
| 10295_chromosome | pcoA | *Phytobacter diazotrophicus* | Pd-PT1 | CMLLFB_04948 | BAC0303\|pcoA\|sp\|Q47452\|PCOA_ECOLX | 100 | 605 | 0 | 0 | 1 | 605 | 1 | 605 | 0 | 1255 | 100 | BAC0303\|pcoA\|sp\|Q47452\|PCOA_ECOLX |
| 10295_chromosome | pcoB | *Phytobacter diazotrophicus* | Pd-PT1 | CMLLFB_04947 | BAC0304\|pcoB\|sp\|Q47453\|PCOB_ECOLX | 100 | 296 | 0 | 0 | 3 | 298 | 1 | 296 | 0 | 609 | 99 | BAC0304\|pcoB\|sp\|Q47453\|PCOB_ECOLX |
| 10295_chromosome | pcoC | *Phytobacter diazotrophicus* | Pd-PT1 | CMLLFB_04946 | BAC0305\|pcoC\|sp\|Q47454\|PCOC_ECOLX | 100 | 126 | 0 | 0 | 1 | 126 | 1 | 126 | 1,04E-75 | 256 | 100 | BAC0305\|pcoC\|sp\|Q47454\|PCOC_ECOLX |
| 10295_chromosome | pcoD | *Phytobacter diazotrophicus* | Pd-PT1 | CMLLFB_04945 | BAC0306\|pcoD\|sp\|Q47455\|PCOD_ECOLX | 99.676 | 309 | 1 | 0 | 1 | 309 | 1 | 309 | 0 | 611 | 100 | BAC0306\|pcoD\|sp\|Q47455\|PCOD_ECOLX |
| 10295_chromosome | pcoE | *Phytobacter diazotrophicus* | Pd-PT1 | CMLLFB_04942 | BAC0307\|pcoE\|sp\|Q47459\|PCOE_ECOLX | 90.972 | 144 | 13 | 0 | 1 | 144 | 1 | 144 | 1.94e-83 | 237 | 100 | BAC0307\|pcoE\|sp\|Q47459\|PCOE_ECOLX |
| 10295_chromosome | pcoR | *Phytobacter diazotrophicus* | Pd-PT1 | CMLLFB_04944 | BAC0308\|pcoR\|sp\|Q47456\|PCOR_ECOLX | 99.558 | 226 | 1 | 0 | 1 | 226 | 1 | 226 | 4.31e-167 | 455 | 100 | BAC0308\|pcoR\|sp\|Q47456\|PCOR_ECOLX |
| 10295_chromosome | pcoS | *Phytobacter diazotrophicus* | Pd-PT1 | CMLLFB_04943 | BAC0309\|pcoS\|sp\|Q47457\|PCOS_ECOLX | 98.712 | 466 | 6 | 0 | 1 | 466 | 1 | 466 | 0 | 945 | 100 | BAC0309\|pcoS\|sp\|Q47457\|PCOS_ECOLX |
| 10295_chromosome | phoB | *Phytobacter diazotrophicus* | Pd-PT1 | CMLLFB_01013 | BAC0530\|phoB\|tr\|C4X6T6\|C4X6T6_KLEPN | 90.991 | 222 | 20 | 0 | 1 | 222 | 15 | 236 | 3,26E-136 | 417 | 99 | BAC0530\|phoB\|tr\|C4X6T6\|C4X6T6_KLEPN |
| 10295_chromosome | phoR | *Phytobacter diazotrophicus* | Pd-PT1 | CMLLFB_01014 | BAC0531\|phoR\|tr\|C4X6T5\|C4X6T5_KLEPN | 81.59 | 478 | 87 | 1 | 1 | 477 | 5 | 482 | 0 | 827 | 99 | BAC0531\|phoR\|tr\|C4X6T5\|C4X6T5_KLEPN |
| 10295_chromosome | pitA | *Phytobacter diazotrophicus* | Pd-PT1 | CMLLFB_00105 | BAC0312\|pitA\|sp\|P0AFJ7\|PITA_ECOLI | 85.972 | 499 | 69 | 1 | 1 | 498 | 1 | 499 | 0 | 844 | 100 | BAC0312\|pitA\|sp\|P0AFJ7\|PITA_ECOLI |
| 10295_chromosome | pstA | *Phytobacter diazotrophicus* | Pd-PT1 | CMLLFB_01764 | BAC0315\|pstA\|sp\|P07654\|PSTA_ECOLI | 91.525 | 295 | 25 | 0 | 1 | 295 | 1 | 295 | 0 | 544 | 100 | BAC0315\|pstA\|sp\|P07654\|PSTA_ECOLI |
| 10295_chromosome | pstB | *Phytobacter diazotrophicus* | Pd-PT1 | CMLLFB_01763 | BAC0316\|pstB\|sp\|P0AAH0\|PSTB_ECOLI | 97.276 | 257 | 7 | 0 | 1 | 257 | 1 | 257 | 0 | 526 | 100 | BAC0316\|pstB\|sp\|P0AAH0\|PSTB_ECOLI |
| 10295_chromosome | pstC | *Phytobacter diazotrophicus* | Pd-PT1 | CMLLFB_01765 | BAC0317\|pstC\|sp\|P0AGH8\|PSTC_ECOLI | 94.984 | 319 | 16 | 0 | 1 | 319 | 1 | 319 | 0 | 594 | 100 | BAC0317\|pstC\|sp\|P0AGH8\|PSTC_ECOLI |
| 10295_chromosome | pstS | *Phytobacter diazotrophicus* | Pd-PT1 | CMLLFB_01766 | BAC0318\|pstS\|sp\|P0AG82\|PSTS_ECOLI | 87.861 | 346 | 42 | 0 | 1 | 346 | 1 | 346 | 0 | 602 | 100 | BAC0318\|pstS\|sp\|P0AG82\|PSTS_ECOLI |
| 10295_chromosome | rcnR/yohL | *Phytobacter diazotrophicus* | Pd-PT1 | CMLLFB_01335 | BAC0332\|rcnR/yohL\|sp\|P64530\|RCNR_ECO | 87.778 | 90 | 11 | 0 | 1 | 90 | 1 | 90 | 2,23E-39 | 161 | 100 | BAC0332\|rcnR/yohL\|sp\|P64530\|RCNR_ECOL |
| 10295_chromosome | robA | *Phytobacter diazotrophicus* | Pd-PT1 | CMLLFB_03039 | BAC0334\|robA\|sp\|P0ACI0\|ROB_ECOLI | 81.315 | 289 | 54 | 0 | 1 | 289 | 1 | 289 | 2,26E-164 | 494 | 100 | BAC0334\|robA\|sp\|P0ACI0\|ROB_ECOLI |
| 10295_chromosome | rpoS | *Phytobacter diazotrophicus* | Pd-PT1 | CMLLFB_01886 | BAC0335\|rpoS\|sp\|P35540\|RPOS_SHIFL | 98.788 | 330 | 4 | 0 | 1 | 330 | 1 | 330 | 0 | 652 | 100 | BAC0335\|rpoS\|sp\|P35540\|RPOS_SHIFL |
| 10295_chromosome | silA | *Phytobacter diazotrophicus* | Pd-PT1 | CMLLFB_04955 | BAC0341\|silA\|sp\|Q9ZHC9\|SILA_SALTM | 99.332 | 1048 | 7 | 0 | 1 | 1048 | 1 | 1048 | 0 | 2106 | 100 | BAC0341\|silA\|sp\|Q9ZHC9\|SILA_SALTM |
| 10295_chromosome | silB | *Phytobacter diazotrophicus* | Pd-PT1 | CMLLFB_04956 | BAC0342\|silB\|sp\|Q9ZHD0\|SILB_SALTM | 96.279 | 430 | 16 | 0 | 1 | 430 | 1 | 430 | 0 | 858 | 100 | BAC0342\|silB\|sp\|Q9ZHD0\|SILB_SALTM |
| 10295_chromosome | silC | *Phytobacter diazotrophicus* | Pd-PT1 | CMLLFB_04958 | BAC0343\|silC\|sp\|Q9ZHD2\|SILC_SALTM | 96.746 | 461 | 15 | 0 | 1 | 461 | 1 | 461 | 0 | 908 | 100 | BAC0343\|silC\|sp\|Q9ZHD2\|SILC_SALTM |
| 10295_chromosome | silE | *Phytobacter diazotrophicus* | Pd-PT1 | CMLLFB_04961 | BAC0344\|silE\|sp\|Q9Z4N3\|SILE_SALTM | 80.42 | 143 | 28 | 0 | 1 | 143 | 1 | 143 | 1.19e-84 | 239 | 100 | BAC0344\|silE\|sp\|Q9Z4N3\|SILE_SALTM |
| 10295_chromosome | silF | *Phytobacter diazotrophicus* | Pd-PT1 | CMLLFB_04957 | tr\|R4WBT7\|R4WBT7_KLEPN | 97.436 | 117 | 3 | 0 | 1 | 117 | 1 | 117 | 1.37e-82 | 232 | 100 | tr\|R4WBT7\|R4WBT7_KLEPN |
| 10295_chromosome | silP | *Phytobacter diazotrophicus* | Pd-PT1 | CMLLFB_04953 | BAC0346\|silP\|sp\|Q9ZHC7\|SILP_SALTM | 98.157 | 814 | 14 | 1 | 1 | 813 | 11 | 824 | 0 | 1625 | 100 | BAC0346\|silP\|sp\|Q9ZHC7\|SILP_SALTM |
| 10295_chromosome | silR | *Phytobacter diazotrophicus* | Pd-PT1 | CMLLFB_04959 | BAC0347\|silR\|sp\|Q9ZHD3\|SILR_SALTM | 92.982 | 228 | 14 | 2 | 1 | 226 | 1 | 228 | 1,07E-136 | 419 | 100 | BAC0347\|silR\|sp\|Q9ZHD3\|SILR_SALTM |
| 10295_chromosome | silS | *Phytobacter diazotrophicus* | Pd-PT1 | CMLLFB_04960 | BAC0348\|silS\|sp\|Q9ZHD4\|SILS_SALTM | 92.713 | 494 | 32 | 3 | 1 | 490 | 1 | 494 | 0 | 922 | 99 | BAC0348\|silS\|sp\|Q9ZHD4\|SILS_SALTM |
| 10295_chromosome | smdA | *Phytobacter diazotrophicus* | Pd-PT1 | CMLLFB_04590 | BAC0353\|smdA\|tr\|A7VN01\|A7VN01_SERMA | 81.261 | 587 | 110 | 0 | 1 | 587 | 1 | 587 | 0 | 951 | 100 | BAC0353\|smdA\|tr\|A7VN01\|A7VN01_SERMA |
| 10295_chromosome | sodA | *Phytobacter diazotrophicus* | Pd-PT1 | CMLLFB_04378 | BAC0368\|sodA\|sp\|P00448\|SODM_ECOLI | 97.087 | 206 | 6 | 0 | 1 | 206 | 1 | 206 | 1,32E-136 | 417 | 100 | BAC0368\|sodA\|sp\|P00448\|SODM_ECOLI |
| 10295_chromosome | sodB | *Phytobacter diazotrophicus* | Pd-PT1 | CMLLFB_00203 | BAC0707\|sodB\|sp\|P0AGD3\|SODF_ECOLI | 90.674 | 193 | 18 | 0 | 1 | 193 | 1 | 193 | 2,05E-117 | 367 | 100 | BAC0707\|sodB\|sp\|P0AGD3\|SODF_ECOLI |
| 10295_chromosome | soxR | *Phytobacter diazotrophicus* | Pd-PT1 | CMLLFB_03943 | BAC0370\|soxR\|sp\|P0ACS2\|SOXR_ECOLI | 88.816 | 152 | 17 | 0 | 1 | 152 | 1 | 152 | 7,89E-86 | 281 | 100 | BAC0370\|soxR\|sp\|P0ACS2\|SOXR_ECOLI |
| 10295_chromosome | soxS | *Phytobacter diazotrophicus* | Pd-PT1 | CMLLFB_03944 | BAC0371\|soxS\|sp\|P0A9E2\|SOXS_ECOLI | 90.476 | 105 | 10 | 0 | 1 | 105 | 1 | 105 | 3.8e-69 | 197 | 98 | BAC0371\|soxS\|sp\|P0A9E2\|SOXS_ECOLI |
| 10295_chromosome | sugE | *Phytobacter diazotrophicus* | Pd-PT1 | CMLLFB_04911 | BAC0378\|sugE\|sp\|P69937\|SUGE_ECOLI | 87.5 | 104 | 13 | 0 | 1 | 104 | 1 | 104 | 3.32e-59 | 172 | 99 | BAC0378\|sugE\|sp\|P69937\|SUGE_ECOLI |
| 10295_chromosome | tolC | *Phytobacter diazotrophicus* | Pd-PT1 | CMLLFB_02063 | BAC0393\|tolC\|sp\|P02930\|TOLC_ECOLI | 86.57 | 484 | 61 | 2 | 1 | 480 | 1 | 484 | 0 | 825 | 99 | BAC0393\|tolC\|sp\|P02930\|TOLC_ECOLI |
| 10295_chromosome | ychH | *Phytobacter diazotrophicus* | Pd-PT1 | CMLLFB_02940 | BAC0434\|ychH\|sp\|P0AB49\|YCHH_ECOLI | 88.043 | 92 | 10 | 1 | 1 | 91 | 1 | 92 | 9,57E-32 | 140 | 100 | BAC0434\|ychH\|sp\|P0AB49\|YCHH_ECOLI |
| 10295_chromosome | yieF | *Phytobacter diazotrophicus* | Pd-PT1 | CMLLFB_01756 | BAC0541\|yieF\|sp\|P0AGE6\|YIEF_ECOLI | 86.631 | 187 | 25 | 0 | 1 | 187 | 1 | 187 | 2.32e-122 | 338 | 99 | BAC0541\|yieF\|sp\|P0AGE6\|YIEF_ECOLI |
| 10295_chromosome | zntR/yhdM | *Phytobacter diazotrophicus* | Pd-PT1 | CMLLFB_04281 | BAC0462\|zntR/yhdM\|sp\|P0ACS5\|ZNTR_EC | 86.861 | 137 | 18 | 0 | 1 | 137 | 1 | 137 | 9.85e-90 | 252 | 99 | BAC0462\|zntR/yhdM\|sp\|P0ACS5\|ZNTR_ECO |

| | | | | | | | | | | | | | | | | | |
|---|---|---|---|---|---|---|---|---|---|---|---|---|---|---|---|---|---|
| 10295_chromosome | znuB/yebI | *Phytobacter diazotrophicus* | Pd-PT1 | CMLLFB_04204 | BAC0464\|znuB/yebI\|sp\|P39832\|ZNUB_ECOL | 93.103 | 261 | 18 | 0 | 1 | 261 | 1 | 261 | 2,35E-158 | 476 | 100 | BAC0464\|znuB/yebI\|sp\|P39832\|ZNUB_ECOL |
| 10295_chromosome | znuC/yebM | *Phytobacter diazotrophicus* | Pd-PT1 | CMLLFB_04205 | BAC0465\|znuC/yebM\|sp\|P0A9X1\|ZNUC_EC | 88 | 250 | 30 | 0 | 1 | 250 | 1 | 250 | 2,53E-148 | 450 | 99 | BAC0465\|znuC/yebM\|sp\|P0A9X1\|ZNUC_ECO |
| 10295_chromosome | zraR/hydH | *Phytobacter diazotrophicus* | Pd-PT1 | CMLLFB_01820 | BAC0467\|zraR/hydH\|sp\|P14375\|ZRAR_ECO | 83.296 | 443 | 72 | 1 | 1 | 443 | 1 | 441 | 0 | 745 | 100 | BAC0467\|zraR/hydH\|sp\|P14375\|ZRAR_ECOL |
| 10295_chromosome | zupT/ygiE | *Phytobacter diazotrophicus* | Pd-PT1 | CMLLFB_02067 | BAC0469\|zupT/ygiE\|sp\|P0A8H3\|ZUPT_ECO | 88.803 | 259 | 27 | 1 | 1 | 259 | 1 | 257 | 9,00E-142 | 431 | 100 | BAC0469\|zupT/ygiE\|sp\|P0A8H3\|ZUPT_ECOL |
| 10295_chromosome | zur/yjbK | *Phytobacter diazotrophicus* | Pd-PT1 | CMLLFB_03964 | BAC0470\|zur/yjbK\|sp\|P0AC51\|ZUR_ECOLI | 88.304 | 171 | 20 | 0 | 1 | 171 | 1 | 171 | 2.17e-114 | 317 | 100 | BAC0470\|zur/yjbK\|sp\|P0AC51\|ZUR_ECOLI |
| 10426_chromosome | acrA | *Phytobacter ursingii* | Pu-PT4e | GEOAHB_04404 | BAC0005\|acrA\|sp\|P0AE06\|ACRA_ECOLI | 84.962 | 399 | 58 | 1 | 1 | 399 | 1 | 397 | 0 | 650 | 100 | BAC0005\|acrA\|sp\|P0AE06\|ACRA_ECOLI |
| 10426_chromosome | acrB | *Phytobacter ursingii* | Pu-PT4e | GEOAHB_04405 | BAC0006\|acrB\|sp\|P31224\|ACRB_ECOLI | 89.418 | 1049 | 111 | 0 | 1 | 1049 | 1 | 1049 | 0 | 1913 | 100 | BAC0006\|acrB\|sp\|P31224\|ACRB_ECOLI |
| 10426_chromosome | acrD | *Phytobacter ursingii* | Pu-PT4e | GEOAHB_01554 | BAC0563\|acrD\|tr\|Q8ZN77\|Q8ZN77_SALTY | 90.531 | 1035 | 98 | 0 | 1 | 1035 | 1 | 1035 | 0 | 1940 | 99 | BAC0563\|acrD\|tr\|Q8ZN77\|Q8ZN77_SALTY |
| 10426_chromosome | actP/yjcG | *Phytobacter ursingii* | Pu-PT4e | GEOAHB_05205 | BAC0564\|actP/yjcG\|sp\|P32705\|ACTP_ECOL | 91.075 | 549 | 49 | 0 | 1 | 549 | 1 | 549 | 0 | 1011 | 100 | BAC0564\|actP/yjcG\|sp\|P32705\|ACTP_ECOLI |
| 10426_chromosome | arsA | *Phytobacter ursingii* | Pu-PT4e | GEOAHB_02836 | BAC0030\|arsA\|sp\|P52145\|ARSA2_ECOLX | 99.142 | 583 | 5 | 0 | 1 | 583 | 1 | 583 | 0 | 1181 | 100 | BAC0030\|arsA\|sp\|P52145\|ARSA2_ECOLX |
| 10426_chromosome | arsA | *Phytobacter ursingii* | Pu-PT4e | GEOAHB_03192 | BAC0030\|arsA\|sp\|P52145\|ARSA2_ECOLX | 99.142 | 583 | 5 | 0 | 1 | 583 | 1 | 583 | 0 | 1181 | 100 | BAC0030\|arsA\|sp\|P52145\|ARSA2_ECOLX |
| 10426_chromosome | arsB | *Phytobacter ursingii* | Pu-PT4e | GEOAHB_02837 | BAC0576\|arsB\|sp\|P52146\|ARSB2_ECOLX | 99.534 | 429 | 2 | 0 | 1 | 429 | 1 | 429 | 0 | 822 | 100 | BAC0576\|arsB\|sp\|P52146\|ARSB2_ECOLX |
| 10426_chromosome | arsB | *Phytobacter ursingii* | Pu-PT4e | GEOAHB_03191 | BAC0576\|arsB\|sp\|P52146\|ARSB2_ECOLX | 99.534 | 429 | 2 | 0 | 1 | 429 | 1 | 429 | 0 | 822 | 100 | BAC0576\|arsB\|sp\|P52146\|ARSB2_ECOLX |
| 10426_chromosome | arsC | *Phytobacter ursingii* | Pu-PT4e | GEOAHB_02838 | BAC0583\|arsC\|sp\|P52147\|ARSC2_ECOLX | 99.291 | 141 | 1 | 0 | 1 | 141 | 1 | 141 | 1.43e-102 | 285 | 100 | BAC0583\|arsC\|sp\|P52147\|ARSC2_ECOLX |
| 10426_chromosome | arsC | *Phytobacter ursingii* | Pu-PT4e | GEOAHB_03190 | BAC0583\|arsC\|sp\|P52147\|ARSC2_ECOLX | 99.291 | 141 | 1 | 0 | 1 | 141 | 1 | 141 | 1.43e-102 | 285 | 100 | BAC0583\|arsC\|sp\|P52147\|ARSC2_ECOLX |
| 10426_chromosome | arsD | *Phytobacter ursingii* | Pu-PT4e | GEOAHB_02835 | BAC0587\|arsD\|sp\|P52148\|ARSD2_ECOLX | 98.333 | 120 | 2 | 0 | 1 | 120 | 1 | 120 | 1,76E-71 | 245 | 100 | BAC0587\|arsD\|sp\|P52148\|ARSD2_ECOLX |
| 10426_chromosome | arsD | *Phytobacter ursingii* | Pu-PT4e | GEOAHB_03193 | BAC0587\|arsD\|sp\|P52148\|ARSD2_ECOLX | 98.333 | 120 | 2 | 0 | 1 | 120 | 1 | 120 | 1,76E-71 | 245 | 100 | BAC0587\|arsD\|sp\|P52148\|ARSD2_ECOLX |
| 10426_chromosome | arsR | *Phytobacter ursingii* | Pu-PT4e | GEOAHB_02834 | BAC0591\|arsR\|sp\|P52144\|ARSR2_ECOLX | 100 | 117 | 0 | 0 | 1 | 117 | 1 | 117 | 2.09e-84 | 237 | 100 | BAC0591\|arsR\|sp\|P52144\|ARSR2_ECOLX |
| 10426_chromosome | arsR | *Phytobacter ursingii* | Pu-PT4e | GEOAHB_03194 | BAC0591\|arsR\|sp\|P52144\|ARSR2_ECOLX | 100 | 117 | 0 | 0 | 1 | 117 | 1 | 117 | 2.09e-84 | 237 | 100 | BAC0591\|arsR\|sp\|P52144\|ARSR2_ECOLX |
| 10426_chromosome | baeR | *Phytobacter ursingii* | Pu-PT4e | GEOAHB_01847 | BAC0039\|baeR\|sp\|P69228\|BAER_ECOLI | 93.333 | 240 | 16 | 0 | 1 | 240 | 1 | 240 | 1,82E-151 | 457 | 100 | BAC0039\|baeR\|sp\|P69228\|BAER_ECOLI |
| 10426_chromosome | bcr | *Phytobacter ursingii* | Pu-PT4e | GEOAHB_01754 | BAC0041\|bcr\|sp\|P28246\|BCR_ECOLI | 86.364 | 396 | 54 | 0 | 1 | 396 | 1 | 396 | 0 | 663 | 99 | BAC0041\|bcr\|sp\|P28246\|BCR_ECOLI |
| 10426_chromosome | bhsA/ycfR/com | *Phytobacter ursingii* | Pu-PT4e | GEOAHB_02269 | BAC0049\|bhsA/ycfR/comC\|sp\|P0AB40\|BHSA | 81.176 | 85 | 16 | 0 | 1 | 85 | 1 | 85 | 8.06e-48 | 142 | 100 | BAC0049\|bhsA/ycfR/comC\|sp\|P0AB40\|BHSA_ |
| 10426_chromosome | copA | *Phytobacter ursingii* | Pu-PT4e | GEOAHB_04382 | BAC0725\|copA\|sp\|Q59385\|COPA_ECOLI | 84.892 | 834 | 125 | 1 | 1 | 833 | 1 | 834 | 0 | 1397 | 100 | BAC0725\|copA\|sp\|Q59385\|COPA_ECOLI |
| 10426_chromosome | corA | *Phytobacter ursingii* | Pu-PT4e | GEOAHB_00406 | BAC0641\|corA\|sp\|P0A2R8\|CORA_SALTY | 95.253 | 316 | 15 | 0 | 1 | 316 | 1 | 316 | 0 | 616 | 100 | BAC0641\|corA\|sp\|P0A2R8\|CORA_SALTY |
| 10426_chromosome | corC | *Phytobacter ursingii* | Pu-PT4e | GEOAHB_04069 | BAC0088\|corC\|sp\|P0A2L3\|CORC_SALTY | 94.178 | 292 | 16 | 1 | 1 | 291 | 1 | 292 | 0 | 529 | 100 | BAC0088\|corC\|sp\|P0A2L3\|CORC_SALTY |
| 10426_chromosome | corD | *Phytobacter ursingii* | Pu-PT4e | GEOAHB_04841 | BAC0644\|corD\|sp\|Q56017\|APAG_SALTY | 85.6 | 125 | 18 | 0 | 1 | 125 | 1 | 125 | 1,25E-61 | 221 | 100 | BAC0644\|corD\|sp\|Q56017\|APAG_SALTY |
| 10426_chromosome | cpxA | *Phytobacter ursingii* | Pu-PT4e | GEOAHB_05569 | BAC0532\|cpxA\|tr\|C4WZK5\|C4WZK5_KLEPN | 94.092 | 457 | 27 | 0 | 1 | 457 | 1 | 457 | 0 | 817 | 100 | BAC0532\|cpxA\|tr\|C4WZK5\|C4WZK5_KLEPN |
| 10426_chromosome | cpxR | *Phytobacter ursingii* | Pu-PT4e | GEOAHB_05568 | BAC0533\|cpxR\|tr\|C4WZK6\|C4WZK6_KLEPN | 96.121 | 232 | 9 | 0 | 1 | 232 | 1 | 232 | 4.62e-155 | 425 | 100 | BAC0533\|cpxR\|tr\|C4WZK6\|C4WZK6_KLEPN |
| 10426_chromosome | cueR/ybbI | *Phytobacter ursingii* | Pu-PT4e | GEOAHB_04381 | BAC0105\|cueR/ybbI\|sp\|P0A9G4\|CUER_ECO | 85.075 | 134 | 20 | 0 | 1 | 134 | 1 | 134 | 9,91E-72 | 244 | 96 | BAC0105\|cueR/ybbI\|sp\|P0A9G4\|CUER_ECOL |
| 10426_chromosome | cutE/lnt | *Phytobacter ursingii* | Pu-PT4e | GEOAHB_04070 | BAC0115\|cutE/lnt\|sp\|P23930\|LNT_ECOLI | 83.953 | 511 | 82 | 0 | 1 | 511 | 1 | 511 | 0 | 886 | 99 | BAC0115\|cutE/lnt\|sp\|P23930\|LNT_ECOLI |
| 10426_chromosome | dsbA | *Phytobacter ursingii* | Pu-PT4e | GEOAHB_05635 | BAC0136\|dsbA\|sp\|P0AEG4\|DSBA_ECOLI | 81.25 | 208 | 38 | 1 | 1 | 207 | 1 | 208 | 5.45e-131 | 362 | 100 | BAC0136\|dsbA\|sp\|P0AEG4\|DSBA_ECOLI |
| 10426_chromosome | dsbB | *Phytobacter ursingii* | Pu-PT4e | GEOAHB_03377 | BAC0137\|dsbB\|sp\|P0A6M2\|DSBB_ECOLI | 81.818 | 176 | 32 | 0 | 1 | 176 | 1 | 176 | 2.84e-111 | 310 | 100 | BAC0137\|dsbB\|sp\|P0A6M2\|DSBB_ECOLI |
| 10426_chromosome | dsbC | *Phytobacter ursingii* | Pu-PT4e | GEOAHB_01104 | BAC0138\|dsbC\|sp\|P0AEG6\|DSBC_ECOLI | 81.435 | 237 | 43 | 1 | 1 | 237 | 1 | 236 | 4,50E-134 | 413 | 100 | BAC0138\|dsbC\|sp\|P0AEG6\|DSBC_ECOLI |
| 10426_chromosome | emmdR | *Phytobacter ursingii* | Pu-PT4e | GEOAHB_02074 | BAC0146\|emmdR\|tr\|D5CJ69\|D5CJ69_ENTC | 89.542 | 459 | 48 | 0 | 1 | 459 | 1 | 459 | 0 | 825 | 99 | BAC0146\|emmdR\|tr\|D5CJ69\|D5CJ69_ENTCC |
| 10426_chromosome | emrA | *Phytobacter ursingii* | Pu-PT4e | GEOAHB_01329 | BAC0147\|emrA\|sp\|P27303\|EMRA_ECOLI | 83.077 | 390 | 66 | 0 | 1 | 390 | 1 | 390 | 0 | 660 | 100 | BAC0147\|emrA\|sp\|P27303\|EMRA_ECOLI |
| 10426_chromosome | emrB | *Phytobacter ursingii* | Pu-PT4e | GEOAHB_01328 | BAC0148\|emrB\|sp\|P0AEJ0\|EMRB_ECOLI | 93.426 | 502 | 33 | 0 | 1 | 502 | 1 | 502 | 0 | 937 | 98 | BAC0148\|emrB\|sp\|P0AEJ0\|EMRB_ECOLI |
| 10426_chromosome | emrD | *Phytobacter ursingii* | Pu-PT4e | GEOAHB_00030 | BAC0149\|emrD\|sp\|P31442\|EMRD_ECOLI | 82.234 | 394 | 69 | 1 | 1 | 394 | 1 | 393 | 0 | 569 | 95 | BAC0149\|emrD\|sp\|P31442\|EMRD_ECOLI |
| 10426_chromosome | emrR | *Phytobacter ursingii* | Pu-PT4e | GEOAHB_01330 | BAC0559\|emrR\|sp\|P0ACR9\|MPRA_ECOLI | 90.857 | 175 | 16 | 0 | 1 | 175 | 1 | 175 | 4.55e-121 | 334 | 99 | BAC0559\|emrR\|sp\|P0ACR9\|MPRA_ECOLI |
| 10426_chromosome | fabI | *Phytobacter ursingii* | Pu-PT4e | GEOAHB_03110 | BAC0156\|fabI\|sp\|P0AEK4\|FABI_ECOLI | 93.893 | 262 | 16 | 0 | 1 | 262 | 1 | 262 | 0 | 510 | 100 | BAC0156\|fabI\|sp\|P0AEK4\|FABI_ECOLI |
| 10426_chromosome | fieF/yiip | *Phytobacter ursingii* | Pu-PT4e | GEOAHB_05566 | BAC0167\|fieF/yiip\|sp\|P69380\|FIEF_ECOLI | 87.671 | 292 | 36 | 0 | 1 | 292 | 1 | 292 | 0 | 516 | 99 | BAC0167\|fieF/yiip\|sp\|P69380\|FIEF_ECOLI |
| 10426_chromosome | glpF | *Phytobacter ursingii* | Pu-PT4e | GEOAHB_00956 | BAC0181\|glpF\|sp\|P0AER0\|GLPF_ECOLI | 92.308 | 78 | 6 | 0 | 1 | 78 | 1 | 78 | 2,22E-31 | 147 | 96 | BAC0181\|glpF\|sp\|P0AER0\|GLPF_ECOLI |
| 10426_chromosome | glpF | *Phytobacter ursingii* | Pu-PT4e | GEOAHB_05553 | BAC0181\|glpF\|sp\|P0AER0\|GLPF_ECOLI | 89.362 | 282 | 29 | 1 | 1 | 282 | 1 | 281 | 0 | 515 | 100 | BAC0181\|glpF\|sp\|P0AER0\|GLPF_ECOLI |
| 10426_chromosome | ibpA | *Phytobacter ursingii* | Pu-PT4e | GEOAHB_00018 | BAC0194\|ibpA\|sp\|P0C054\|IBPA_ECOLI | 94.161 | 137 | 8 | 0 | 1 | 137 | 1 | 137 | 1.9e-95 | 266 | 100 | BAC0194\|ibpA\|sp\|P0C054\|IBPA_ECOLI |
| 10426_chromosome | ibpB | *Phytobacter ursingii* | Pu-PT4e | GEOAHB_00019 | BAC0195\|ibpB\|sp\|P0C058\|IBPB_ECOLI | 80.986 | 142 | 27 | 0 | 1 | 142 | 1 | 142 | 5,01E-70 | 243 | 100 | BAC0195\|ibpB\|sp\|P0C058\|IBPB_ECOLI |
| 10426_chromosome | iclR | *Phytobacter ursingii* | Pu-PT4e | GEOAHB_05282 | BAC0196\|iclR\|sp\|P16528\|ICLR_ECOLI | 87.226 | 274 | 35 | 0 | 1 | 274 | 1 | 274 | 0 | 495 | 99 | BAC0196\|iclR\|sp\|P16528\|ICLR_ECOLI |
| 10426_chromosome | kexD | *Phytobacter ursingii* | Pu-PT4e | GEOAHB_02600 | BAC0492\|kexD\|tr\|A6TA71\|A6TA71_KLEP7 | 86.403 | 1037 | 141 | 0 | 1 | 1037 | 1 | 1037 | 0 | 1841 | 99 | BAC0492\|kexD\|tr\|A6TA71\|A6TA71_KLEP7 |
| 10426_chromosome | kpnE | *Phytobacter ursingii* | Pu-PT4e | GEOAHB_02723 | BAC0476\|kpnE\|tr\|C4X7Z3\|C4X7Z3_KLEPN | 80 | 120 | 24 | 0 | 1 | 120 | 1 | 120 | 4.06e-64 | 186 | 100 | BAC0476\|kpnE\|tr\|C4X7Z3\|C4X7Z3_KLEPN |
| 10426_chromosome | kpnF | *Phytobacter ursingii* | Pu-PT4e | GEOAHB_02724 | BAC0477\|kpnF\|tr\|C4X7Z4\|C4X7Z4_KLEPN | 82.569 | 109 | 19 | 0 | 1 | 109 | 1 | 109 | 3.55e-61 | 177 | 100 | BAC0477\|kpnF\|tr\|C4X7Z4\|C4X7Z4_KLEPN |
| 10426_chromosome | kpnO | *Phytobacter ursingii* | Pu-PT4e | GEOAHB_01737 | BAC0529\|kpnO\|tr\|C4XBC3\|C4XBC3_KLEPN | 81.067 | 375 | 59 | 3 | 1 | 373 | 1 | 365 | 0 | 602 | 100 | BAC0529\|kpnO\|tr\|C4XBC3\|C4XBC3_KLEPN |
| 10426_chromosome | marA | *Phytobacter ursingii* | Pu-PT4e | GEOAHB_02807 | BAC0560\|marA\|sp\|P0ACH5\|MARA_ECOLI | 92.126 | 127 | 10 | 0 | 1 | 127 | 1 | 127 | 2,63E-71 | 245 | 100 | BAC0560\|marA\|sp\|P0ACH5\|MARA_ECOLI |
| 10426_chromosome | marR | *Phytobacter ursingii* | Pu-PT4e | GEOAHB_02808 | BAC0561\|marR\|sp\|P27245\|MARR_ECOLI | 87.5 | 144 | 18 | 0 | 11 | 154 | 1 | 144 | 5,68E-79 | 266 | 94 | BAC0561\|marR\|sp\|P27245\|MARR_ECOLI |
| 10426_chromosome | mdfA/cmr | *Phytobacter ursingii* | Pu-PT4e | GEOAHB_03876 | BAC0208\|mdfA/cmr\|sp\|P0AEY8\|MDFA_ECO | 86.308 | 409 | 56 | 0 | 1 | 409 | 1 | 409 | 0 | 713 | 99 | BAC0208\|mdfA/cmr\|sp\|P0AEY8\|MDFA_ECOL |
| 10426_chromosome | mdtB/yegN | *Phytobacter ursingii* | Pu-PT4e | GEOAHB_01851 | BAC0211\|mdtB/yegN\|sp\|P76398\|MDTB_ECO | 89.904 | 1040 | 105 | 0 | 1 | 1040 | 1 | 1040 | 0 | 1832 | 100 | BAC0211\|mdtB/yegN\|sp\|P76398\|MDTB_ECOL |
| 10426_chromosome | mdtC/yegO | *Phytobacter ursingii* | Pu-PT4e | GEOAHB_01850 | BAC0212\|mdtC/yegO\|sp\|P76399\|MDTC_ECO | 89.951 | 1025 | 103 | 0 | 1 | 1025 | 1 | 1025 | 0 | 1828 | 100 | BAC0212\|mdtC/yegO\|sp\|P76399\|MDTC_ECO |
| 10426_chromosome | mdtG/yceE | *Phytobacter ursingii* | Pu-PT4e | GEOAHB_02207 | BAC0215\|mdtG/yceE\|sp\|P25744\|MDTG_ECO | 84.328 | 402 | 60 | 1 | 2 | 403 | 5 | 403 | 0 | 660 | 98 | BAC0215\|mdtG/yceE\|sp\|P25744\|MDTG_ECO |
| 10426_chromosome | mdtK/ydhE | *Phytobacter ursingii* | Pu-PT4e | GEOAHB_02500 | BAC0218\|mdtK/ydhE\|sp\|P37340\|MDTK_ECO | 88.84 | 457 | 51 | 0 | 1 | 457 | 1 | 457 | 0 | 810 | 100 | BAC0218\|mdtK/ydhE\|sp\|P37340\|MDTK_ECOL |
| 10426_chromosome | mgtA | *Phytobacter ursingii* | Pu-PT4e | GEOAHB_05041 | BAC0087\|mgtA\|sp\|P0ABB8\|ATMA_ECOLI | 85.683 | 901 | 126 | 1 | 1 | 901 | 1 | 898 | 0 | 1607 | 100 | BAC0087\|mgtA\|sp\|P0ABB8\|ATMA_ECOLI |
| 10426_chromosome | mntH/yfeP | *Phytobacter ursingii* | Pu-PT4e | GEOAHB_01597 | BAC0251\|mntH/yfeP\|sp\|P0A769\|MNTH_ECO | 89.563 | 412 | 43 | 0 | 1 | 412 | 1 | 412 | 0 | 728 | 100 | BAC0251\|mntH/yfeP\|sp\|P0A769\|MNTH_ECOL |
| 10426_chromosome | mntP/yebN | *Phytobacter ursingii* | Pu-PT4e | GEOAHB_03482 | BAC0252\|mntP/yebN\|sp\|P76264\|MNTP_ECO | 84.409 | 186 | 29 | 0 | 1 | 186 | 1 | 186 | 3,61E-100 | 323 | 99 | BAC0252\|mntP/yebN\|sp\|P76264\|MNTP_ECO |
| 10426_chromosome | mntR | *Phytobacter ursingii* | Pu-PT4e | GEOAHB_03922 | BAC0253\|mntR\|sp\|P0A9F1\|MNTR_ECOLI | 88.235 | 153 | 17 | 1 | 1 | 152 | 1 | 153 | 2.04e-93 | 263 | 97 | BAC0253\|mntR\|sp\|P0A9F1\|MNTR_ECOLI |
| 10426_chromosome | modA | *Phytobacter ursingii* | Pu-PT4e | GEOAHB_03982 | BAC0609\|modA\|sp\|P37329\|MODA_ECOLI | 84.314 | 255 | 40 | 0 | 1 | 255 | 1 | 255 | 2,11E-145 | 443 | 99 | BAC0609\|modA\|sp\|P37329\|MODA_ECOLI |
| 10426_chromosome | modB | *Phytobacter ursingii* | Pu-PT4e | GEOAHB_03981 | BAC0610\|modB\|sp\|P0AF01\|MODB_ECOLI | 92.576 | 229 | 17 | 0 | 1 | 229 | 1 | 229 | 1,09E-125 | 391 | 100 | BAC0610\|modB\|sp\|P0AF01\|MODB_ECOLI |
| 10426_chromosome | modC | *Phytobacter ursingii* | Pu-PT4e | GEOAHB_03980 | BAC0611\|modC\|sp\|P09833\|MODC_ECOLI | 86.648 | 352 | 47 | 0 | 1 | 352 | 1 | 352 | 0 | 590 | 100 | BAC0611\|modC\|sp\|P09833\|MODC_ECOLI |
| 10426_chromosome | ncrA | *Phytobacter ursingii* | Pu-PT4e | GEOAHB_00825 | BAC0698\|ncrA\|tr\|Q1KLR2\|Q1KLR2_SERMA | 82.407 | 432 | 76 | 0 | 1 | 432 | 1 | 432 | 0 | 718 | 100 | BAC0698\|ncrA\|tr\|Q1KLR2\|Q1KLR2_SERMA |
| 10426_chromosome | ncrC | *Phytobacter ursingii* | Pu-PT4e | GEOAHB_00827 | BAC0265\|ncrC\|tr\|D5CKG5\|D5CKG5_ENTCC | 86.649 | 382 | 43 | 2 | 1 | 382 | 1 | 374 | 0 | 683 | 99 | BAC0265\|ncrC\|tr\|D5CKG5\|D5CKG5_ENTCC |
| 10426_chromosome | nfsA | *Phytobacter ursingii* | Pu-PT4e | GEOAHB_03863 | BAC0540\|nfsA\|sp\|P17117\|NFSA_ECOLI | 82.083 | 240 | 43 | 0 | 1 | 240 | 1 | 240 | 1,55E-129 | 402 | 100 | BAC0540\|nfsA\|sp\|P17117\|NFSA_ECOLI |
| 10426_chromosome | nikA | *Phytobacter ursingii* | Pu-PT4e | GEOAHB_05475 | BAC0270\|nikA\|sp\|P33590\|NIKA_ECOLI | 81.071 | 523 | 99 | 0 | 1 | 523 | 2 | 524 | 0 | 896 | 100 | BAC0270\|nikA\|sp\|P33590\|NIKA_ECOLI |
| 10426_chromosome | nikB | *Phytobacter ursingii* | Pu-PT4e | GEOAHB_05476 | BAC0271\|nikB\|sp\|P33591\|NIKB_ECOLI | 83.758 | 314 | 51 | 0 | 1 | 314 | 1 | 314 | 0 | 548 | 100 | BAC0271\|nikB\|sp\|P33591\|NIKB_ECOLI |
| 10426_chromosome | nikC | *Phytobacter ursingii* | Pu-PT4e | GEOAHB_05477 | BAC0272\|nikC\|sp\|P0AFA9\|NIKC_ECOLI | 84.477 | 277 | 43 | 0 | 1 | 277 | 1 | 277 | 2,11E-146 | 447 | 100 | BAC0272\|nikC\|sp\|P0AFA9\|NIKC_ECOLI |
| 10426_chromosome | nikR | *Phytobacter ursingii* | Pu-PT4e | GEOAHB_05480 | BAC0275\|nikR\|sp\|P0A6Z6\|NIKR_ECOLI | 84.848 | 132 | 20 | 0 | 1 | 132 | 1 | 132 | 1,48E-54 | 204 | 89 | BAC0275\|nikR\|sp\|P0A6Z6\|NIKR_ECOLI |
| 10426_chromosome | nirB | *Phytobacter ursingii* | Pu-PT4e | GEOAHB_00826 | BAC0277\|nirB\|tr\|Q6RUG2\|Q6RUG2_KLEOX | 85.393 | 89 | 13 | 0 | 1 | 89 | 1 | 89 | 6,43E-39 | 158 | 100 | BAC0277\|nirB\|tr\|Q6RUG2\|Q6RUG2_KLEOX |
| 10426_chromosome | ostA/lptD | *Phytobacter ursingii* | Pu-PT4e | GEOAHB_04837 | BAC0296\|ostA/lptD\|sp\|P31554\|LPTD_ECOL | 82.015 | 784 | 137 | 3 | 9 | 788 | 1 | 784 | 0 | 1363 | 99 | BAC0296\|ostA/lptD\|sp\|P31554\|LPTD_ECOLI |
| 10426_chromosome | oxyRkp | *Phytobacter ursingii* | Pu-PT4e | GEOAHB_05522 | BAC0536\|oxyRkp\|tr\|C4WZN6\|C4WZN6_KLE | 97.705 | 305 | 7 | 0 | 1 | 305 | 1 | 305 | 0 | 611 | 100 | BAC0536\|oxyRkp\|tr\|C4WZN6\|C4WZN6_KLEP |
| 10426_chromosome | phoB | *Phytobacter ursingii* | Pu-PT4e | GEOAHB_02344 | BAC0530\|phoB\|tr\|C4X6T6\|C4X6T6_KLEPN | 90.541 | 222 | 21 | 0 | 1 | 222 | 15 | 236 | 3,08E-135 | 415 | 99 | BAC0530\|phoB\|tr\|C4X6T6\|C4X6T6_KLEPN |
| 10426_chromosome | phoR | *Phytobacter ursingii* | Pu-PT4e | GEOAHB_02343 | BAC0531\|phoR\|tr\|C4X6T5\|C4X6T5_KLEPN | 81.172 | 478 | 89 | 1 | 1 | 477 | 5 | 482 | 0 | 823 | 99 | BAC0531\|phoR\|tr\|C4X6T5\|C4X6T5_KLEPN |
| 10426_chromosome | pitA | *Phytobacter ursingii* | Pu-PT4e | GEOAHB_00349 | BAC0312\|pitA\|sp\|P0AFJ7\|PITA_ECOLI | 85.772 | 499 | 70 | 1 | 1 | 498 | 1 | 499 | 0 | 848 | 100 | BAC0312\|pitA\|sp\|P0AFJ7\|PITA_ECOLI |
| 10426_chromosome | pstA | *Phytobacter ursingii* | Pu-PT4e | GEOAHB_05676 | BAC0315\|pstA\|sp\|P07654\|PSTA_ECOLI | 91.186 | 295 | 26 | 0 | 1 | 295 | 1 | 295 | 0 | 541 | 100 | BAC0315\|pstA\|sp\|P07654\|PSTA_ECOLI |
| 10426_chromosome | pstB | *Phytobacter ursingii* | Pu-PT4e | GEOAHB_05677 | BAC0316\|pstB\|sp\|P0AAH0\|PSTB_ECOLI | 97.276 | 257 | 7 | 0 | 1 | 257 | 1 | 257 | 0 | 526 | 100 | BAC0316\|pstB\|sp\|P0AAH0\|PSTB_ECOLI |
| 10426_chromosome | pstC | *Phytobacter ursingii* | Pu-PT4e | GEOAHB_05675 | BAC0317\|pstC\|sp\|P0AGH8\|PSTC_ECOLI | 94.671 | 319 | 17 | 0 | 1 | 319 | 1 | 319 | 0 | 593 | 100 | BAC0317\|pstC\|sp\|P0AGH8\|PSTC_ECOLI |
| 10426_chromosome | pstS | *Phytobacter ursingii* | Pu-PT4e | GEOAHB_05674 | BAC0318\|pstS\|sp\|P0AG82\|PSTS_ECOLI | 87.861 | 346 | 42 | 0 | 1 | 346 | 1 | 346 | 0 | 602 | 100 | BAC0318\|pstS\|sp\|P0AG82\|PSTS_ECOLI |
| 10426_chromosome | rcnR/yohL | *Phytobacter ursingii* | Pu-PT4e | GEOAHB_01462 | BAC0332\|rcnR/yohL\|sp\|P64530\|RCNR_ECO | 87.778 | 90 | 11 | 0 | 1 | 90 | 1 | 90 | 2,35E-39 | 161 | 100 | BAC0332\|rcnR/yohL\|sp\|P64530\|RCNR_ECOL |
| 10426_chromosome | robA | *Phytobacter ursingii* | Pu-PT4e | GEOAHB_04900 | BAC0334\|robA\|sp\|P0ACI0\|ROB_ECOLI | 82.007 | 289 | 52 | 0 | 1 | 289 | 1 | 289 | 0 | 498 | 100 | BAC0334\|robA\|sp\|P0ACI0\|ROB_ECOLI |
| 10426_chromosome | rpoS | *Phytobacter ursingii* | Pu-PT4e | GEOAHB_01245 | BAC0335\|rpoS\|sp\|P35540\|RPOS_SHIFL | 98.788 | 330 | 4 | 0 | 1 | 330 | 1 | 330 | 0 | 652 | 100 | BAC0335\|rpoS\|sp\|P35540\|RPOS_SHIFL |
| 10426_chromosome | smdA | *Phytobacter ursingii* | Pu-PT4e | GEOAHB_04438 | BAC0353\|smdA\|tr\|A7VN01\|A7VN01_SERMA | 81.431 | 587 | 109 | 0 | 1 | 587 | 1 | 587 | 0 | 954 | 100 | BAC0353\|smdA\|tr\|A7VN01\|A7VN01_SERMA |
| 10426_chromosome | sodA | *Phytobacter ursingii* | Pu-PT4e | GEOAHB_05573 | BAC0368\|sodA\|sp\|P00448\|SODM_ECOLI | 97.087 | 206 | 6 | 0 | 1 | 206 | 1 | 206 | 1,32E-136 | 417 | 100 | BAC0368\|sodA\|sp\|P00448\|SODM_ECOLI |
| 10426_chromosome | sodB | *Phytobacter ursingii* | Pu-PT4e | GEOAHB_02512 | BAC0707\|sodB\|sp\|P0AGD3\|SODF_ECOLI | 90.674 | 193 | 18 | 0 | 1 | 193 | 1 | 193 | 4.61e-133 | 366 | 100 | BAC0707\|sodB\|sp\|P0AGD3\|SODF_ECOLI |
| 10426_chromosome | soxR | *Phytobacter ursingii* | Pu-PT4e | GEOAHB_05214 | BAC0370\|soxR\|sp\|P0ACS2\|SOXR_ECOLI | 90.132 | 152 | 15 | 0 | 1 | 152 | 1 | 152 | 3.24e-102 | 285 | 100 | BAC0370\|soxR\|sp\|P0ACS2\|SOXR_ECOLI |
| 10426_chromosome | soxS | *Phytobacter ursingii* | Pu-PT4e | GEOAHB_05215 | BAC0371\|soxS\|sp\|P0A9E2\|SOXS_ECOLI | 90.476 | 105 | 10 | 0 | 1 | 105 | 1 | 105 | 4.9e-69 | 197 | 98 | BAC0371\|soxS\|sp\|P0A9E2\|SOXS_ECOLI |
| 10426_chromosome | sugE | *Phytobacter ursingii* | Pu-PT4e | GEOAHB_05157 | BAC0378\|sugE\|sp\|P69937\|SUGE_ECOLI | 87.5 | 104 | 13 | 0 | 1 | 104 | 1 | 104 | 2.53e-59 | 172 | 99 | BAC0378\|sugE\|sp\|P69937\|SUGE_ECOLI |
| 10426_chromosome | tolC | *Phytobacter ursingii* | Pu-PT4e | GEOAHB_00874 | BAC0393\|tolC\|sp\|P02930\|TOLC_ECOLI | 86.777 | 484 | 60 | 2 | 1 | 480 | 1 | 484 | 0 | 823 | 99 | BAC0393\|tolC\|sp\|P02930\|TOLC_ECOLI |
| 10426_chromosome | ychH | *Phytobacter ursingii* | Pu-PT4e | GEOAHB_03225 | BAC0434\|ychH\|sp\|P0AB49\|YCHH_ECOLI | 86.957 | 92 | 11 | 1 | 1 | 91 | 1 | 92 | 1,89E-30 | 139 | 100 | BAC0434\|ychH\|sp\|P0AB49\|YCHH_ECOLI |

| | | | | | | | | | | | | | | | | | | |
|---|---|---|---|---|---|---|---|---|---|---|---|---|---|---|---|---|---|---|
| 10426_chromosome | yieF | *Phytobacter ursingii* | Pu-PT4e | | GEOAHB_05683 | BAC0541\|yieF\|sp\|P0AGE6\|YIEF_ECOLI | 83.422 | 187 | 31 | 0 | 1 | 187 | 1 | 187 | 8,88E-103 | 327 | 99 | BAC0541\|yieF\|sp\|P0AGE6\|YIEF_ECOLI |
| 10426_chromosome | zntR/yhdM | *Phytobacter ursingii* | Pu-PT4e | | GEOAHB_00543 | BAC0462\|zntR/yhdM\|sp\|P0ACS5\|ZNTR_ECO | 86.429 | 140 | 19 | 0 | 1 | 140 | 1 | 140 | 8.27e-91 | 255 | 99 | BAC0462\|zntR/yhdM\|sp\|P0ACS5\|ZNTR_ECO |
| 10426_chromosome | znuB/yebI | *Phytobacter ursingii* | Pu-PT4e | | GEOAHB_03526 | BAC0464\|znuB/yebI\|sp\|P39832\|ZNUB_ECOL | 92.337 | 261 | 20 | 0 | 1 | 261 | 1 | 261 | 7,69E-158 | 475 | 100 | BAC0464\|znuB/yebI\|sp\|P39832\|ZNUB_ECOL |
| 10426_chromosome | znuC/yebM | *Phytobacter ursingii* | Pu-PT4e | | GEOAHB_03525 | BAC0465\|znuC/yebM\|sp\|P0A9X1\|ZNUC_EC | 88 | 250 | 30 | 0 | 1 | 250 | 1 | 250 | 6,78E-149 | 449 | 99 | BAC0465\|znuC/yebM\|sp\|P0A9X1\|ZNUC_ECO |
| 10426_chromosome | zraR/hydH | *Phytobacter ursingii* | Pu-PT4e | | GEOAHB_05297 | BAC0467\|zraR/hydH\|sp\|P14375\|ZRAR_ECO | 82.432 | 444 | 74 | 2 | 1 | 443 | 1 | 441 | 0 | 736 | 100 | BAC0467\|zraR/hydH\|sp\|P14375\|ZRAR_ECOL |
| 10426_chromosome | zupT/ygiE | *Phytobacter ursingii* | Pu-PT4e | | GEOAHB_00870 | BAC0469\|zupT/ygiE\|sp\|P0A8H3\|ZUPT_ECO | 88.803 | 259 | 27 | 1 | 1 | 259 | 1 | 257 | 1,59E-140 | 431 | 100 | BAC0469\|zupT/ygiE\|sp\|P0A8H3\|ZUPT_ECOL |
| 10426_chromosome | zur/yjbK | *Phytobacter ursingii* | Pu-PT4e | | GEOAHB_05232 | BAC0470\|zur/yjbK\|sp\|P0AC51\|ZUR_ECOLI | 88.304 | 171 | 20 | 0 | 1 | 171 | 1 | 171 | 1.9e-114 | 317 | 100 | BAC0470\|zur/yjbK\|sp\|P0AC51\|ZUR_ECOLI |
| 10426_plasmid_2 | fecA | *Phytobacter ursingii* | Pu-PT4e | 11 | PLGIGO_0206 | sp\|P13036\|FECA_ECOLI | 98.837 | 774 | 9 | 0 | 1 | 774 | 1 | 774 | 0 | 1577 | 100 | sp\|P13036\|FECA_ECOLI |
| 10426_plasmid_2 | fecB | *Phytobacter ursingii* | Pu-PT4e | 11 | PLGIGO_0205 | sp\|P15028\|FECB_ECOLI | 95.333 | 300 | 14 | 0 | 1 | 300 | 1 | 300 | 0 | 581 | 100 | sp\|P15028\|FECB_ECOLI |
| 10426_plasmid_2 | fecC | *Phytobacter ursingii* | Pu-PT4e | 11 | PLGIGO_0204 | sp\|P15030\|FECC_ECOLI | 96.687 | 332 | 11 | 0 | 1 | 332 | 1 | 332 | 0 | 624 | 100 | sp\|P15030\|FECC_ECOLI |
| 10426_plasmid_2 | fecD | *Phytobacter ursingii* | Pu-PT4e | 11 | PLGIGO_0203 | BAC0163\|fecD\|sp\|P15029\|FECD_ECOLI | 91.509 | 318 | 27 | 0 | 1 | 318 | 1 | 318 | 0 | 540 | 100 | BAC0163\|fecD\|sp\|P15029\|FECD_ECOLI |
| 10426_plasmid_2 | fecE | *Phytobacter ursingii* | Pu-PT4e | 11 | PLGIGO_0202 | tr\|A0ABT5CZL2\|A0ABT5CZL2_9ENTR | 100 | 255 | 0 | 0 | 1 | 255 | 1 | 255 | 0 | 519 | 100 | tr\|A0ABT5CZL2\|A0ABT5CZL2_9ENTR |
| 10426_plasmid_2 | fecI | *Phytobacter ursingii* | Pu-PT4e | 11 | PLGIGO_0208 | sp\|P23484\|FECI_ECOLI | 97.11 | 173 | 5 | 0 | 1 | 173 | 1 | 173 | 2.8e-125 | 345 | 100 | sp\|P23484\|FECI_ECOLI |
| 10426_plasmid_2 | fecR | *Phytobacter ursingii* | Pu-PT4e | 11 | PLGIGO_0207 | sp\|P23485\|FECR_ECOLI | 98.423 | 317 | 5 | 0 | 1 | 317 | 1 | 317 | 0 | 633 | 100 | sp\|P23485\|FECR_ECOLI |
| 10426_plasmid_2 | merA | *Phytobacter ursingii* | Pu-PT4e | 11 | PLGIGO_0082 | sp\|P08332\|MERA_SHIFL | 99.645 | 564 | 2 | 0 | 1 | 564 | 1 | 564 | 0 | 1135 | 100 | sp\|P08332\|MERA_SHIFL |
| 10426_plasmid_2 | merA | *Phytobacter ursingii* | Pu-PT4e | 11 | PLGIGO_0193 | sp\|P94702\|MERA_ENTAG | 99.643 | 561 | 2 | 0 | 1 | 561 | 1 | 561 | 0 | 1133 | 100 | sp\|P94702\|MERA_ENTAG |
| 10426_plasmid_2 | merC | *Phytobacter ursingii* | Pu-PT4e | 11 | PLGIGO_0083 | sp\|Q50919\|MERC_SHIFL | 100 | 140 | 0 | 0 | 1 | 140 | 1 | 140 | 1,47E-83 | 277 | 100 | sp\|Q50919\|MERC_SHIFL |
| 10426_plasmid_2 | merC | *Phytobacter ursingii* | Pu-PT4e | 11 | PLGIGO_0192 | BAC0664\|merC\|tr\|O66048\|O66048_PSEST | 80.142 | 141 | 28 | 0 | 1 | 141 | 1 | 141 | 2,01E-63 | 226 | 100 | BAC0664\|merC\|tr\|O66048\|O66048_PSEST |
| 10426_plasmid_2 | merD | *Phytobacter ursingii* | Pu-PT4e | 11 | PLGIGO_0081 | sp\|P20102\|MERD_SHIFL | 99.167 | 120 | 1 | 0 | 1 | 120 | 1 | 120 | 1.89e-82 | 232 | 100 | sp\|P20102\|MERD_SHIFL |
| 10426_plasmid_2 | merD | *Phytobacter ursingii* | Pu-PT4e | 11 | PLGIGO_0194 | sp\|P0A2Q7\|MERD_ENTAG | 100 | 121 | 0 | 0 | 1 | 121 | 1 | 121 | 1.72e-83 | 235 | 100 | sp\|P0A2Q7\|MERD_ENTAG |
| 10426_plasmid_2 | merE | *Phytobacter ursingii* | Pu-PT4e | 11 | PLGIGO_0080 | sp\|Q7AKA4\|MERE_SHIFL | 100 | 78 | 0 | 0 | 1 | 78 | 1 | 78 | 6.93e-53 | 154 | 100 | sp\|Q7AKA4\|MERE_SHIFL |
| 10426_plasmid_2 | merE | *Phytobacter ursingii* | Pu-PT4e | 11 | PLGIGO_0195 | BAC0672\|merE\|tr\|Q79BE4\|Q79BE4_PSEST | 96.154 | 78 | 3 | 0 | 1 | 78 | 1 | 78 | 2,00E-51 | 150 | 100 | BAC0672\|merE\|tr\|Q79BE4\|Q79BE4_PSEST |
| 10426_plasmid_2 | merP | *Phytobacter ursingii* | Pu-PT4e | 11 | PLGIGO_0084 | sp\|P04129\|MERP_SHIFL | 100 | 91 | 0 | 0 | 1 | 91 | 1 | 91 | 1.16e-61 | 177 | 100 | sp\|P04129\|MERP_SHIFL |
| 10426_plasmid_2 | merP | *Phytobacter ursingii* | Pu-PT4e | 11 | PLGIGO_0191 | sp\|P0A218\|MERP_ENTCL | 100 | 91 | 0 | 0 | 1 | 91 | 1 | 91 | 9,90E-49 | 182 | 100 | sp\|P0A218\|MERP_ENTCL |
| 10426_plasmid_2 | merR | *Phytobacter ursingii* | Pu-PT4e | 11 | PLGIGO_0086 | sp\|P0A2Q9\|MERR_SHIFL | 100 | 144 | 0 | 0 | 1 | 144 | 1 | 144 | 2,18E-90 | 295 | 100 | sp\|P0A2Q9\|MERR_SHIFL |
| 10426_plasmid_2 | merR | *Phytobacter ursingii* | Pu-PT4e | 11 | PLGIGO_0189 | BAC0689\|merR\|tr\|Q934S8\|Q934S8_THIFE | 88.742 | 151 | 17 | 0 | 1 | 151 | 1 | 151 | 1.76e-98 | 275 | 100 | BAC0689\|merR\|tr\|Q934S8\|Q934S8_THIFE |
| 10426_plasmid_2 | merT | *Phytobacter ursingii* | Pu-PT4e | 11 | PLGIGO_0085 | BAC0693\|merT\|tr\|Q79F00\|Q79F00_9PSED | 100 | 116 | 0 | 0 | 1 | 116 | 1 | 116 | 1.86e-80 | 227 | 100 | BAC0693\|merT\|tr\|Q79F00\|Q79F00_9PSED |
| 10426_plasmid_2 | merT | *Phytobacter ursingii* | Pu-PT4e | 11 | PLGIGO_0190 | sp\|P94700\|MERT_ENTAG | 100 | 126 | 0 | 0 | 1 | 126 | 1 | 126 | 2,49E-73 | 250 | 100 | sp\|P94700\|MERT_ENTAG |
| 10426_plasmid_2 | pcoA | *Phytobacter ursingii* | Pu-PT4e | 11 | PLGIGO_0114 | BAC0303\|pcoA\|sp\|Q47452\|PCOA_ECOLX | 100 | 605 | 0 | 0 | 1 | 605 | 1 | 605 | 0 | 1255 | 100 | BAC0303\|pcoA\|sp\|Q47452\|PCOA_ECOLX |
| 10426_plasmid_2 | pcoB | *Phytobacter ursingii* | Pu-PT4e | 11 | PLGIGO_0113 | BAC0304\|pcoB\|sp\|Q47453\|PCOB_ECOLX | 99.662 | 296 | 1 | 0 | 3 | 298 | 1 | 296 | 0 | 608 | 99 | BAC0304\|pcoB\|sp\|Q47453\|PCOB_ECOLX |
| 10426_plasmid_2 | pcoC | *Phytobacter ursingii* | Pu-PT4e | 11 | PLGIGO_0112 | BAC0305\|pcoC\|sp\|Q47454\|PCOC_ECOLX | 100 | 126 | 0 | 0 | 1 | 126 | 1 | 126 | 1,04E-75 | 256 | 100 | BAC0305\|pcoC\|sp\|Q47454\|PCOC_ECOLX |
| 10426_plasmid_2 | pcoD | *Phytobacter ursingii* | Pu-PT4e | 11 | PLGIGO_0111 | BAC0306\|pcoD\|sp\|Q47455\|PCOD_ECOLX | 100 | 309 | 0 | 0 | 1 | 309 | 1 | 309 | 0 | 612 | 100 | BAC0306\|pcoD\|sp\|Q47455\|PCOD_ECOLX |
| 10426_plasmid_2 | pcoE | *Phytobacter ursingii* | Pu-PT4e | 11 | PLGIGO_0108 | BAC0307\|pcoE\|sp\|Q47459\|PCOE_ECOLX | 90.972 | 144 | 13 | 0 | 1 | 144 | 1 | 144 | 1.94e-83 | 237 | 100 | BAC0307\|pcoE\|sp\|Q47459\|PCOE_ECOLX |
| 10426_plasmid_2 | pcoR | *Phytobacter ursingii* | Pu-PT4e | 11 | PLGIGO_0110 | BAC0308\|pcoR\|sp\|Q47456\|PCOR_ECOLX | 100 | 226 | 0 | 0 | 1 | 226 | 1 | 226 | 6,75E-153 | 457 | 100 | BAC0308\|pcoR\|sp\|Q47456\|PCOR_ECOLX |
| 10426_plasmid_2 | pcoS | *Phytobacter ursingii* | Pu-PT4e | 11 | PLGIGO_0109 | BAC0309\|pcoS\|sp\|Q47457\|PCOS_ECOLX | 98.712 | 466 | 6 | 0 | 1 | 466 | 1 | 466 | 0 | 945 | 100 | BAC0309\|pcoS\|sp\|Q47457\|PCOS_ECOLX |
| 10426_plasmid_2 | silA | *Phytobacter ursingii* | Pu-PT4e | 11 | PLGIGO_0122 | BAC0341\|silA\|sp\|Q9ZHC9\|SILA_SALTM | 99.141 | 1048 | 9 | 0 | 1 | 1048 | 1 | 1048 | 0 | 2103 | 100 | BAC0341\|silA\|sp\|Q9ZHC9\|SILA_SALTM |
| 10426_plasmid_2 | silB | *Phytobacter ursingii* | Pu-PT4e | 11 | PLGIGO_0123 | BAC0342\|silB\|sp\|Q9ZHD0\|SILB_SALTM | 96.047 | 430 | 17 | 0 | 1 | 430 | 1 | 430 | 0 | 857 | 100 | BAC0342\|silB\|sp\|Q9ZHD0\|SILB_SALTM |
| 10426_plasmid_2 | silC | *Phytobacter ursingii* | Pu-PT4e | 11 | PLGIGO_0125 | BAC0343\|silC\|sp\|Q9ZHD2\|SILC_SALTM | 96.746 | 461 | 15 | 0 | 1 | 461 | 1 | 461 | 0 | 908 | 100 | BAC0343\|silC\|sp\|Q9ZHD2\|SILC_SALTM |
| 10426_plasmid_2 | silE | *Phytobacter ursingii* | Pu-PT4e | 11 | PLGIGO_0128 | BAC0344\|silE\|sp\|Q9Z4N3\|SILE_SALTM | 86.014 | 143 | 20 | 0 | 1 | 143 | 1 | 143 | 3,92E-72 | 248 | 100 | BAC0344\|silE\|sp\|Q9Z4N3\|SILE_SALTM |
| 10426_plasmid_2 | silF | *Phytobacter ursingii* | Pu-PT4e | 11 | PLGIGO_0124 | tr\|R4WBT7\|R4WBT7_KLEPN | 97.436 | 117 | 3 | 0 | 1 | 117 | 1 | 117 | 1.37e-82 | 232 | 100 | tr\|R4WBT7\|R4WBT7_KLEPN |
| 10426_plasmid_2 | silP | *Phytobacter ursingii* | Pu-PT4e | 11 | PLGIGO_0119 | BAC0346\|silP\|sp\|Q9ZHC7\|SILP_SALTM | 98.403 | 814 | 12 | 1 | 1 | 813 | 11 | 824 | 0 | 1629 | 100 | BAC0346\|silP\|sp\|Q9ZHC7\|SILP_SALTM |
| 10426_plasmid_2 | silR | *Phytobacter ursingii* | Pu-PT4e | 11 | PLGIGO_0126 | BAC0347\|silR\|sp\|Q9ZHD3\|SILR_SALTM | 92.982 | 228 | 14 | 2 | 1 | 226 | 1 | 228 | 1,07E-136 | 419 | 100 | BAC0347\|silR\|sp\|Q9ZHD3\|SILR_SALTM |
| 10426_plasmid_2 | silS | *Phytobacter ursingii* | Pu-PT4e | 11 | PLGIGO_0127 | BAC0348\|silS\|sp\|Q9ZHD4\|SILS_SALTM | 91.498 | 494 | 38 | 3 | 1 | 490 | 1 | 494 | 0 | 907 | 99 | BAC0348\|silS\|sp\|Q9ZHD4\|SILS_SALTM |
| 10466_plasmid_0 | arsA | *Phytobacter ursingii* | Pu-PT4e | 13 | BOFLIH_0153 | BAC0030\|arsA\|sp\|P52145\|ARSA2_ECOLX | 99.142 | 583 | 5 | 0 | 1 | 583 | 1 | 583 | 0 | 1181 | 100 | BAC0030\|arsA\|sp\|P52145\|ARSA2_ECOLX |
| 10466_plasmid_0 | arsB | *Phytobacter ursingii* | Pu-PT4e | 13 | BOFLIH_0152 | BAC0576\|arsB\|sp\|P52146\|ARSB2_ECOLX | 99.534 | 429 | 2 | 0 | 1 | 429 | 1 | 429 | 0 | 822 | 100 | BAC0576\|arsB\|sp\|P52146\|ARSB2_ECOLX |
| 10466_plasmid_0 | arsC | *Phytobacter ursingii* | Pu-PT4e | 13 | BOFLIH_0151 | BAC0583\|arsC\|sp\|P52147\|ARSC2_ECOLX | 99.291 | 141 | 1 | 0 | 1 | 141 | 1 | 141 | 1.43e-102 | 285 | 100 | BAC0583\|arsC\|sp\|P52147\|ARSC2_ECOLX |
| 10466_plasmid_0 | arsD | *Phytobacter ursingii* | Pu-PT4e | 13 | BOFLIH_0154 | BAC0587\|arsD\|sp\|P52148\|ARSD2_ECOLX | 98.333 | 120 | 2 | 0 | 1 | 120 | 1 | 120 | 1,76E-71 | 245 | 100 | BAC0587\|arsD\|sp\|P52148\|ARSD2_ECOLX |
| 10466_plasmid_0 | arsR | *Phytobacter ursingii* | Pu-PT4e | 13 | BOFLIH_0155 | BAC0591\|arsR\|sp\|P52144\|ARSR2_ECOLX | 100 | 117 | 0 | 0 | 1 | 117 | 1 | 117 | 2.09e-84 | 237 | 100 | BAC0591\|arsR\|sp\|P52144\|ARSR2_ECOLX |
| 10466_plasmid_0 | fecA | *Phytobacter ursingii* | Pu-PT4e | 13 | BOFLIH_0023 | sp\|P13036\|FECA_ECOLI | 98.837 | 774 | 9 | 0 | 1 | 774 | 1 | 774 | 0 | 1577 | 100 | sp\|P13036\|FECA_ECOLI |
| 10466_plasmid_0 | fecB | *Phytobacter ursingii* | Pu-PT4e | 13 | BOFLIH_0024 | sp\|P15028\|FECB_ECOLI | 95.333 | 300 | 14 | 0 | 1 | 300 | 1 | 300 | 0 | 581 | 100 | sp\|P15028\|FECB_ECOLI |
| 10466_plasmid_0 | fecC | *Phytobacter ursingii* | Pu-PT4e | 13 | BOFLIH_0025 | sp\|P15030\|FECC_ECOLI | 96.687 | 332 | 11 | 0 | 1 | 332 | 1 | 332 | 0 | 624 | 100 | sp\|P15030\|FECC_ECOLI |
| 10466_plasmid_0 | fecD | *Phytobacter ursingii* | Pu-PT4e | 13 | BOFLIH_0026 | BAC0163\|fecD\|sp\|P15029\|FECD_ECOLI | 91.509 | 318 | 27 | 0 | 1 | 318 | 1 | 318 | 0 | 540 | 100 | BAC0163\|fecD\|sp\|P15029\|FECD_ECOLI |
| 10466_plasmid_0 | fecE | *Phytobacter ursingii* | Pu-PT4e | 13 | BOFLIH_0027 | tr\|A0ABT5CZL2\|A0ABT5CZL2_9ENTR | 100 | 255 | 0 | 0 | 1 | 255 | 1 | 255 | 0 | 519 | 100 | tr\|A0ABT5CZL2\|A0ABT5CZL2_9ENTR |
| 10466_plasmid_0 | fecI | *Phytobacter ursingii* | Pu-PT4e | 13 | BOFLIH_0021 | sp\|P23484\|FECI_ECOLI | 97.11 | 173 | 5 | 0 | 1 | 173 | 1 | 173 | 2.8e-125 | 345 | 100 | sp\|P23484\|FECI_ECOLI |
| 10466_plasmid_0 | fecR | *Phytobacter ursingii* | Pu-PT4e | 13 | BOFLIH_0022 | sp\|P23485\|FECR_ECOLI | 98.423 | 317 | 5 | 0 | 1 | 317 | 1 | 317 | 0 | 633 | 100 | sp\|P23485\|FECR_ECOLI |
| 10466_plasmid_0 | pcoA | *Phytobacter ursingii* | Pu-PT4e | 13 | BOFLIH_0131 | BAC0303\|pcoA\|sp\|Q47452\|PCOA_ECOLX | 100 | 605 | 0 | 0 | 1 | 605 | 1 | 605 | 0 | 1255 | 100 | BAC0303\|pcoA\|sp\|Q47452\|PCOA_ECOLX |
| 10466_plasmid_0 | pcoB | *Phytobacter ursingii* | Pu-PT4e | 13 | BOFLIH_0132 | BAC0304\|pcoB\|sp\|Q47453\|PCOB_ECOLX | 99.662 | 296 | 1 | 0 | 3 | 298 | 1 | 296 | 0 | 608 | 99 | BAC0304\|pcoB\|sp\|Q47453\|PCOB_ECOLX |
| 10466_plasmid_0 | pcoC | *Phytobacter ursingii* | Pu-PT4e | 13 | BOFLIH_0133 | BAC0305\|pcoC\|sp\|Q47454\|PCOC_ECOLX | 100 | 126 | 0 | 0 | 1 | 126 | 1 | 126 | 1,04E-75 | 256 | 100 | BAC0305\|pcoC\|sp\|Q47454\|PCOC_ECOLX |
| 10466_plasmid_0 | pcoD | *Phytobacter ursingii* | Pu-PT4e | 13 | BOFLIH_0134 | BAC0306\|pcoD\|sp\|Q47455\|PCOD_ECOLX | 100 | 309 | 0 | 0 | 1 | 309 | 1 | 309 | 0 | 612 | 100 | BAC0306\|pcoD\|sp\|Q47455\|PCOD_ECOLX |
| 10466_plasmid_0 | pcoE | *Phytobacter ursingii* | Pu-PT4e | 13 | BOFLIH_0137 | BAC0307\|pcoE\|sp\|Q47459\|PCOE_ECOLX | 90.972 | 144 | 13 | 0 | 1 | 144 | 1 | 144 | 1.94e-83 | 237 | 100 | BAC0307\|pcoE\|sp\|Q47459\|PCOE_ECOLX |
| 10466_plasmid_0 | pcoR | *Phytobacter ursingii* | Pu-PT4e | 13 | BOFLIH_0135 | BAC0308\|pcoR\|sp\|Q47456\|PCOR_ECOLX | 100 | 226 | 0 | 0 | 1 | 226 | 1 | 226 | 6,75E-153 | 457 | 100 | BAC0308\|pcoR\|sp\|Q47456\|PCOR_ECOLX |
| 10466_plasmid_0 | pcoS | *Phytobacter ursingii* | Pu-PT4e | 13 | BOFLIH_0136 | BAC0309\|pcoS\|sp\|Q47457\|PCOS_ECOLX | 98.712 | 466 | 6 | 0 | 1 | 466 | 1 | 466 | 0 | 945 | 100 | BAC0309\|pcoS\|sp\|Q47457\|PCOS_ECOLX |
| 10466_plasmid_0 | silA | *Phytobacter ursingii* | Pu-PT4e | 13 | BOFLIH_0124 | BAC0341\|silA\|sp\|Q9ZHC9\|SILA_SALTM | 99.141 | 1048 | 9 | 0 | 1 | 1048 | 1 | 1048 | 0 | 2103 | 100 | BAC0341\|silA\|sp\|Q9ZHC9\|SILA_SALTM |
| 10466_plasmid_0 | silB | *Phytobacter ursingii* | Pu-PT4e | 13 | BOFLIH_0123 | BAC0342\|silB\|sp\|Q9ZHD0\|SILB_SALTM | 96.047 | 430 | 17 | 0 | 1 | 430 | 1 | 430 | 0 | 857 | 100 | BAC0342\|silB\|sp\|Q9ZHD0\|SILB_SALTM |
| 10466_plasmid_0 | silC | *Phytobacter ursingii* | Pu-PT4e | 13 | BOFLIH_0121 | BAC0343\|silC\|sp\|Q9ZHD2\|SILC_SALTM | 96.746 | 461 | 15 | 0 | 1 | 461 | 1 | 461 | 0 | 908 | 100 | BAC0343\|silC\|sp\|Q9ZHD2\|SILC_SALTM |
| 10466_plasmid_0 | silE | *Phytobacter ursingii* | Pu-PT4e | 13 | BOFLIH_0118 | BAC0344\|silE\|sp\|Q9Z4N3\|SILE_SALTM | 86.014 | 143 | 20 | 0 | 1 | 143 | 1 | 143 | 3,92E-72 | 248 | 100 | BAC0344\|silE\|sp\|Q9Z4N3\|SILE_SALTM |
| 10466_plasmid_0 | silF | *Phytobacter ursingii* | Pu-PT4e | 13 | BOFLIH_0122 | tr\|R4WBT7\|R4WBT7_KLEPN | 97.436 | 117 | 3 | 0 | 1 | 117 | 1 | 117 | 1.37e-82 | 232 | 100 | tr\|R4WBT7\|R4WBT7_KLEPN |
| 10466_plasmid_0 | silP | *Phytobacter ursingii* | Pu-PT4e | 13 | BOFLIH_0126 | BAC0346\|silP\|sp\|Q9ZHC7\|SILP_SALTM | 98.403 | 814 | 12 | 1 | 1 | 813 | 11 | 824 | 0 | 1629 | 100 | BAC0346\|silP\|sp\|Q9ZHC7\|SILP_SALTM |
| 10466_plasmid_0 | silR | *Phytobacter ursingii* | Pu-PT4e | 13 | BOFLIH_0120 | BAC0347\|silR\|sp\|Q9ZHD3\|SILR_SALTM | 92.982 | 228 | 14 | 2 | 1 | 226 | 1 | 228 | 1,07E-136 | 419 | 100 | BAC0347\|silR\|sp\|Q9ZHD3\|SILR_SALTM |
| 10466_plasmid_0 | silS | *Phytobacter ursingii* | Pu-PT4e | 13 | BOFLIH_0119 | BAC0348\|silS\|sp\|Q9ZHD4\|SILS_SALTM | 91.498 | 494 | 38 | 3 | 1 | 490 | 1 | 494 | 0 | 907 | 99 | BAC0348\|silS\|sp\|Q9ZHD4\|SILS_SALTM |
| 10466_plasmid_1 | merA | *Phytobacter ursingii* | Pu-PT4e | 11 | KNNHEB_0025 | sp\|P94702\|MERA_ENTAG | 99.643 | 561 | 2 | 0 | 1 | 561 | 1 | 561 | 0 | 1133 | 100 | sp\|P94702\|MERA_ENTAG |
| 10466_plasmid_1 | merA | *Phytobacter ursingii* | Pu-PT4e | 11 | KNNHEB_0127 | sp\|P08332\|MERA_SHIFL | 99.645 | 564 | 2 | 0 | 1 | 564 | 1 | 564 | 0 | 1135 | 100 | sp\|P08332\|MERA_SHIFL |
| 10466_plasmid_1 | merC | *Phytobacter ursingii* | Pu-PT4e | 11 | KNNHEB_0024 | BAC0664\|merC\|tr\|O66048\|O66048_PSEST | 80.142 | 141 | 28 | 0 | 1 | 141 | 1 | 141 | 2,01E-63 | 226 | 100 | BAC0664\|merC\|tr\|O66048\|O66048_PSEST |
| 10466_plasmid_1 | merC | *Phytobacter ursingii* | Pu-PT4e | 11 | KNNHEB_0128 | sp\|Q50919\|MERC_SHIFL | 100 | 140 | 0 | 0 | 1 | 140 | 1 | 140 | 1,47E-83 | 277 | 100 | sp\|Q50919\|MERC_SHIFL |
| 10466_plasmid_1 | merD | *Phytobacter ursingii* | Pu-PT4e | 11 | KNNHEB_0026 | sp\|P0A2Q7\|MERD_ENTAG | 100 | 121 | 0 | 0 | 1 | 121 | 1 | 121 | 1.72e-83 | 235 | 100 | sp\|P0A2Q7\|MERD_ENTAG |
| 10466_plasmid_1 | merD | *Phytobacter ursingii* | Pu-PT4e | 11 | KNNHEB_0126 | sp\|P20102\|MERD_SHIFL | 99.167 | 120 | 1 | 0 | 1 | 120 | 1 | 120 | 1.89e-82 | 232 | 100 | sp\|P20102\|MERD_SHIFL |
| 10466_plasmid_1 | merE | *Phytobacter ursingii* | Pu-PT4e | 11 | KNNHEB_0027 | BAC0672\|merE\|tr\|Q79BE4\|Q79BE4_PSEST | 96.154 | 78 | 3 | 0 | 1 | 78 | 1 | 78 | 2,00E-51 | 150 | 100 | BAC0672\|merE\|tr\|Q79BE4\|Q79BE4_PSEST |
| 10466_plasmid_1 | merE | *Phytobacter ursingii* | Pu-PT4e | 11 | KNNHEB_0125 | sp\|Q7AKA4\|MERE_SHIFL | 100 | 78 | 0 | 0 | 1 | 78 | 1 | 78 | 6.93e-53 | 154 | 100 | sp\|Q7AKA4\|MERE_SHIFL |
| 10466_plasmid_1 | merP | *Phytobacter ursingii* | Pu-PT4e | 11 | KNNHEB_0023 | sp\|P0A218\|MERP_ENTCL | 100 | 91 | 0 | 0 | 1 | 91 | 1 | 91 | 9,90E-49 | 182 | 100 | sp\|P0A218\|MERP_ENTCL |
| 10466_plasmid_1 | merP | *Phytobacter ursingii* | Pu-PT4e | 11 | KNNHEB_0129 | sp\|P04129\|MERP_SHIFL | 100 | 91 | 0 | 0 | 1 | 91 | 1 | 91 | 1.16e-61 | 177 | 100 | sp\|P04129\|MERP_SHIFL |
| 10466_plasmid_1 | merR | *Phytobacter ursingii* | Pu-PT4e | 11 | KNNHEB_0021 | BAC0689\|merR\|tr\|Q934S8\|Q934S8_THIFE | 88.742 | 151 | 17 | 0 | 1 | 151 | 1 | 151 | 1.76e-98 | 275 | 100 | BAC0689\|merR\|tr\|Q934S8\|Q934S8_THIFE |
| 10466_plasmid_1 | merR | *Phytobacter ursingii* | Pu-PT4e | 11 | KNNHEB_0131 | sp\|P0A2Q9\|MERR_SHIFL | 100 | 144 | 0 | 0 | 1 | 144 | 1 | 144 | 2,18E-90 | 295 | 100 | sp\|P0A2Q9\|MERR_SHIFL |
| 10466_plasmid_1 | merT | *Phytobacter ursingii* | Pu-PT4e | 11 | KNNHEB_0022 | sp\|P94700\|MERT_ENTAG | 100 | 126 | 0 | 0 | 1 | 126 | 1 | 126 | 2,49E-73 | 250 | 100 | sp\|P94700\|MERT_ENTAG |
| 10466_plasmid_1 | merT | *Phytobacter ursingii* | Pu-PT4e | 11 | KNNHEB_0130 | BAC0693\|merT\|tr\|Q79F00\|Q79F00_9PSED | 100 | 116 | 0 | 0 | 1 | 116 | 1 | 116 | 1.86e-80 | 227 | 100 | BAC0693\|merT\|tr\|Q79F00\|Q79F00_9PSED |
| 10466_chromosome | acrA | *Phytobacter ursingii* | Pu-PT4e | | MPLBPM_04363 | BAC0005\|acrA\|sp\|P0AE06\|ACRA_ECOLI | 84.962 | 399 | 58 | 1 | 1 | 399 | 1 | 397 | 0 | 650 | 100 | BAC0005\|acrA\|sp\|P0AE06\|ACRA_ECOLI |
| 10466_chromosome | acrB | *Phytobacter ursingii* | Pu-PT4e | | MPLBPM_04362 | BAC0006\|acrB\|sp\|P31224\|ACRB_ECOLI | 89.418 | 1049 | 111 | 0 | 1 | 1049 | 1 | 1049 | 0 | 1913 | 100 | BAC0006\|acrB\|sp\|P31224\|ACRB_ECOLI |
| 10466_chromosome | acrD | *Phytobacter ursingii* | Pu-PT4e | | MPLBPM_03636 | BAC0563\|acrD\|tr\|Q8ZN77\|Q8ZN77_SALTY | 90.531 | 1035 | 98 | 0 | 1 | 1035 | 1 | 1035 | 0 | 1940 | 99 | BAC0563\|acrD\|tr\|Q8ZN77\|Q8ZN77_SALTY |
| 10466_chromosome | actP/yjcG | *Phytobacter ursingii* | Pu-PT4e | | MPLBPM_03478 | BAC0564\|actP/yjcG\|sp\|P32705\|ACTP_ECOL | 91.075 | 549 | 49 | 0 | 1 | 549 | 1 | 549 | 0 | 1011 | 100 | BAC0564\|actP/yjcG\|sp\|P32705\|ACTP_ECOLI |
| 10466_chromosome | baeR | *Phytobacter ursingii* | Pu-PT4e | | MPLBPM_04968 | BAC0039\|baeR\|sp\|P69228\|BAER_ECOLI | 93.333 | 240 | 16 | 0 | 1 | 240 | 1 | 240 | 1,82E-151 | 457 | 100 | BAC0039\|baeR\|sp\|P69228\|BAER_ECOLI |
| 10466_chromosome | bcr | *Phytobacter ursingii* | Pu-PT4e | | MPLBPM_03170 | BAC0041\|bcr\|sp\|P28246\|BCR_ECOLI | 86.364 | 396 | 54 | 0 | 1 | 396 | 1 | 396 | 0 | 663 | 99 | BAC0041\|bcr\|sp\|P28246\|BCR_ECOLI |
| 10466_chromosome | bhsA/ycfR/com | *Phytobacter ursingii* | Pu-PT4e | | MPLBPM_02504 | BAC0049\|bhsA/ycfR/comC\|sp\|P0AB40\|BHSA | 81.176 | 85 | 16 | 0 | 1 | 85 | 1 | 85 | 8.06e-48 | 142 | 100 | BAC0049\|bhsA/ycfR/comC\|sp\|P0AB40\|BHSA_ |

| | | | | | | | | | | | | | | | | | |
|---|---|---|---|---|---|---|---|---|---|---|---|---|---|---|---|---|---|
| 10466_chromosome | copA | *Phytobacter ursingii* | Pu-PT4e | MPLBPM_01458 | BAC0725\|copA\|sp\|Q59385\|COPA_ECOLI | 84.892 | 834 | 125 | 1 | 1 | 833 | 1 | 834 | 0 | 1397 | 100 | BAC0725\|copA\|sp\|Q59385\|COPA_ECOLI |
| 10466_chromosome | corA | *Phytobacter ursingii* | Pu-PT4e | MPLBPM_01861 | BAC0641\|corA\|sp\|P0A2R8\|CORA_SALTY | 95.253 | 316 | 15 | 0 | 1 | 316 | 1 | 316 | 0 | 616 | 100 | BAC0641\|corA\|sp\|P0A2R8\|CORA_SALTY |
| 10466_chromosome | corC | *Phytobacter ursingii* | Pu-PT4e | MPLBPM_01509 | BAC0088\|corC\|sp\|P0A2L3\|CORC_SALTY | 94.178 | 292 | 16 | 1 | 1 | 291 | 1 | 292 | 0 | 529 | 100 | BAC0088\|corC\|sp\|P0A2L3\|CORC_SALTY |
| 10466_chromosome | corD | *Phytobacter ursingii* | Pu-PT4e | MPLBPM_04562 | BAC0644\|corD\|sp\|Q56017\|APAG_SALTY | 85.6 | 125 | 18 | 0 | 1 | 125 | 1 | 125 | 1,25E-61 | 221 | 100 | BAC0644\|corD\|sp\|Q56017\|APAG_SALTY |
| 10466_chromosome | cpxA | *Phytobacter ursingii* | Pu-PT4e | MPLBPM_04241 | BAC0532\|cpxA\|tr\|C4WZK5\|C4WZK5_KLEPN | 94.092 | 457 | 27 | 0 | 1 | 457 | 1 | 457 | 0 | 817 | 100 | BAC0532\|cpxA\|tr\|C4WZK5\|C4WZK5_KLEPN |
| 10466_chromosome | cpxR | *Phytobacter ursingii* | Pu-PT4e | MPLBPM_04242 | BAC0533\|cpxR\|tr\|C4WZK6\|C4WZK6_KLEPN | 96.121 | 232 | 9 | 0 | 1 | 232 | 1 | 232 | 4.62e-155 | 425 | 100 | BAC0533\|cpxR\|tr\|C4WZK6\|C4WZK6_KLEPN |
| 10466_chromosome | cueR/ybbI | *Phytobacter ursingii* | Pu-PT4e | MPLBPM_01459 | BAC0105\|cueR/ybbI\|sp\|P0A9G4\|CUER_ECO | 85.075 | 134 | 20 | 0 | 1 | 134 | 1 | 134 | 9,91E-72 | 244 | 96 | BAC0105\|cueR/ybbI\|sp\|P0A9G4\|CUER_ECOL |
| 10466_chromosome | cutE/lnt | *Phytobacter ursingii* | Pu-PT4e | MPLBPM_01510 | BAC0115\|cutE/lnt\|sp\|P23930\|LNT_ECOLI | 83.953 | 511 | 82 | 0 | 1 | 511 | 1 | 511 | 0 | 886 | 99 | BAC0115\|cutE/lnt\|sp\|P23930\|LNT_ECOLI |
| 10466_chromosome | dsbA | *Phytobacter ursingii* | Pu-PT4e | MPLBPM_04176 | BAC0136\|dsbA\|sp\|P0AEG4\|DSBA_ECOLI | 81.25 | 208 | 38 | 1 | 1 | 207 | 1 | 208 | 5.45e-131 | 362 | 100 | BAC0136\|dsbA\|sp\|P0AEG4\|DSBA_ECOLI |
| 10466_chromosome | dsbB | *Phytobacter ursingii* | Pu-PT4e | MPLBPM_05099 | BAC0137\|dsbB\|sp\|P0A6M2\|DSBB_ECOLI | 81.818 | 176 | 32 | 0 | 1 | 176 | 1 | 176 | 2.84e-111 | 310 | 100 | BAC0137\|dsbB\|sp\|P0A6M2\|DSBB_ECOLI |
| 10466_chromosome | dsbC | *Phytobacter ursingii* | Pu-PT4e | MPLBPM_00299 | BAC0138\|dsbC\|sp\|P0AEG6\|DSBC_ECOLI | 81.435 | 237 | 43 | 1 | 1 | 237 | 1 | 236 | 4,50E-134 | 413 | 100 | BAC0138\|dsbC\|sp\|P0AEG6\|DSBC_ECOLI |
| 10466_chromosome | emmdR | *Phytobacter ursingii* | Pu-PT4e | MPLBPM_00349 | BAC0146\|emmdR\|tr\|D5CJ69\|D5CJ69_ENTC | 89.542 | 459 | 48 | 0 | 1 | 459 | 1 | 459 | 0 | 825 | 99 | BAC0146\|emmdR\|tr\|D5CJ69\|D5CJ69_ENTCC |
| 10466_chromosome | emrA | *Phytobacter ursingii* | Pu-PT4e | MPLBPM_04103 | BAC0147\|emrA\|sp\|P27303\|EMRA_ECOLI | 83.077 | 390 | 66 | 0 | 1 | 390 | 1 | 390 | 0 | 660 | 100 | BAC0147\|emrA\|sp\|P27303\|EMRA_ECOLI |
| 10466_chromosome | emrB | *Phytobacter ursingii* | Pu-PT4e | MPLBPM_04104 | BAC0148\|emrB\|sp\|P0AEJ0\|EMRB_ECOLI | 93.426 | 502 | 33 | 0 | 1 | 502 | 1 | 502 | 0 | 937 | 98 | BAC0148\|emrB\|sp\|P0AEJ0\|EMRB_ECOLI |
| 10466_chromosome | emrD | *Phytobacter ursingii* | Pu-PT4e | MPLBPM_05271 | BAC0149\|emrD\|sp\|P31442\|EMRD_ECOLI | 82.234 | 394 | 69 | 1 | 1 | 394 | 1 | 393 | 0 | 569 | 95 | BAC0149\|emrD\|sp\|P31442\|EMRD_ECOLI |
| 10466_chromosome | emrR | *Phytobacter ursingii* | Pu-PT4e | MPLBPM_04102 | BAC0559\|emrR\|sp\|P0ACR9\|MPRA_ECOLI | 90.857 | 175 | 16 | 0 | 1 | 175 | 1 | 175 | 4.55e-121 | 334 | 99 | BAC0559\|emrR\|sp\|P0ACR9\|MPRA_ECOLI |
| 10466_chromosome | fabI | *Phytobacter ursingii* | Pu-PT4e | MPLBPM_01909 | BAC0156\|fabI\|sp\|P0AEK4\|FABI_ECOLI | 93.893 | 262 | 16 | 0 | 1 | 262 | 1 | 262 | 0 | 510 | 100 | BAC0156\|fabI\|sp\|P0AEK4\|FABI_ECOLI |
| 10466_chromosome | fieF/yiip | *Phytobacter ursingii* | Pu-PT4e | MPLBPM_04244 | BAC0167\|fieF/yiip\|sp\|P69380\|FIEF_ECOLI | 87.671 | 292 | 36 | 0 | 1 | 292 | 1 | 292 | 0 | 516 | 99 | BAC0167\|fieF/yiip\|sp\|P69380\|FIEF_ECOLI |
| 10466_chromosome | glpF | *Phytobacter ursingii* | Pu-PT4e | MPLBPM_01518 | BAC0181\|glpF\|sp\|P0AER0\|GLPF_ECOLI | 92.308 | 78 | 6 | 0 | 1 | 78 | 1 | 78 | 2,22E-31 | 147 | 96 | BAC0181\|glpF\|sp\|P0AER0\|GLPF_ECOLI |
| 10466_chromosome | glpF | *Phytobacter ursingii* | Pu-PT4e | MPLBPM_04257 | BAC0181\|glpF\|sp\|P0AER0\|GLPF_ECOLI | 89.362 | 282 | 29 | 1 | 1 | 282 | 1 | 281 | 0 | 515 | 100 | BAC0181\|glpF\|sp\|P0AER0\|GLPF_ECOLI |
| 10466_chromosome | ibpA | *Phytobacter ursingii* | Pu-PT4e | MPLBPM_04710 | BAC0194\|ibpA\|sp\|P0C054\|IBPA_ECOLI | 94.161 | 137 | 8 | 0 | 1 | 137 | 1 | 137 | 1.9e-95 | 266 | 100 | BAC0194\|ibpA\|sp\|P0C054\|IBPA_ECOLI |
| 10466_chromosome | ibpB | *Phytobacter ursingii* | Pu-PT4e | MPLBPM_04711 | BAC0195\|ibpB\|sp\|P0C058\|IBPB_ECOLI | 80.986 | 142 | 27 | 0 | 1 | 142 | 1 | 142 | 5,01E-70 | 243 | 100 | BAC0195\|ibpB\|sp\|P0C058\|IBPB_ECOLI |
| 10466_chromosome | iclR | *Phytobacter ursingii* | Pu-PT4e | MPLBPM_03534 | BAC0196\|iclR\|sp\|P16528\|ICLR_ECOLI | 87.226 | 274 | 35 | 0 | 1 | 274 | 1 | 274 | 0 | 495 | 99 | BAC0196\|iclR\|sp\|P16528\|ICLR_ECOLI |
| 10466_chromosome | kexD | *Phytobacter ursingii* | Pu-PT4e | MPLBPM_00341 | BAC0492\|kexD\|tr\|A6TA71\|A6TA71_KLEP7 | 84.804 | 204 | 31 | 0 | 1 | 204 | 834 | 1037 | 1,84E-96 | 340 | 99 | BAC0492\|kexD\|tr\|A6TA71\|A6TA71_KLEP7 |
| 10466_chromosome | kexD | *Phytobacter ursingii* | Pu-PT4e | MPLBPM_00342 | BAC0492\|kexD\|tr\|A6TA71\|A6TA71_KLEP7 | 87.266 | 801 | 102 | 0 | 1 | 801 | 1 | 801 | 0 | 1449 | 99 | BAC0492\|kexD\|tr\|A6TA71\|A6TA71_KLEP7 |
| 10466_chromosome | kpnE | *Phytobacter ursingii* | Pu-PT4e | MPLBPM_02405 | BAC0476\|kpnE\|tr\|C4X7Z3\|C4X7Z3_KLEPN | 80 | 120 | 24 | 0 | 1 | 120 | 1 | 120 | 4.06e-64 | 186 | 100 | BAC0476\|kpnE\|tr\|C4X7Z3\|C4X7Z3_KLEPN |
| 10466_chromosome | kpnF | *Phytobacter ursingii* | Pu-PT4e | MPLBPM_02406 | BAC0477\|kpnF\|tr\|C4X7Z4\|C4X7Z4_KLEPN | 82.569 | 109 | 19 | 0 | 1 | 109 | 1 | 109 | 3.55e-61 | 177 | 100 | BAC0477\|kpnF\|tr\|C4X7Z4\|C4X7Z4_KLEPN |
| 10466_chromosome | kpnO | *Phytobacter ursingii* | Pu-PT4e | MPLBPM_03153 | BAC0529\|kpnO\|tr\|C4XBC3\|C4XBC3_KLEPN | 81.067 | 375 | 59 | 3 | 1 | 373 | 1 | 365 | 0 | 602 | 100 | BAC0529\|kpnO\|tr\|C4XBC3\|C4XBC3_KLEPN |
| 10466_chromosome | marA | *Phytobacter ursingii* | Pu-PT4e | MPLBPM_00531 | BAC0560\|marA\|sp\|P0ACH5\|MARA_ECOLI | 92.126 | 127 | 10 | 0 | 1 | 127 | 1 | 127 | 2,63E-71 | 245 | 100 | BAC0560\|marA\|sp\|P0ACH5\|MARA_ECOLI |
| 10466_chromosome | marR | *Phytobacter ursingii* | Pu-PT4e | MPLBPM_00532 | BAC0561\|marR\|sp\|P27245\|MARR_ECOLI | 87.5 | 144 | 18 | 0 | 11 | 154 | 1 | 144 | 5,68E-79 | 266 | 94 | BAC0561\|marR\|sp\|P27245\|MARR_ECOLI |
| 10466_chromosome | mdfA/cmr | *Phytobacter ursingii* | Pu-PT4e | MPLBPM_01294 | BAC0208\|mdfA/cmr\|sp\|P0AEY8\|MDFA_ECO | 86.308 | 409 | 56 | 0 | 1 | 409 | 1 | 409 | 0 | 713 | 99 | BAC0208\|mdfA/cmr\|sp\|P0AEY8\|MDFA_ECOL |
| 10466_chromosome | mdtB/yegN | *Phytobacter ursingii* | Pu-PT4e | MPLBPM_04972 | BAC0211\|mdtB/yegN\|sp\|P76398\|MDTB_ECO | 89.904 | 1040 | 105 | 0 | 1 | 1040 | 1 | 1040 | 0 | 1832 | 100 | BAC0211\|mdtB/yegN\|sp\|P76398\|MDTB_ECOL |
| 10466_chromosome | mdtC/yegO | *Phytobacter ursingii* | Pu-PT4e | MPLBPM_04971 | BAC0212\|mdtC/yegO\|sp\|P76399\|MDTC_ECO | 89.951 | 1025 | 103 | 0 | 1 | 1025 | 1 | 1025 | 0 | 1828 | 100 | BAC0212\|mdtC/yegO\|sp\|P76399\|MDTC_ECO |
| 10466_chromosome | mdtG/yceE | *Phytobacter ursingii* | Pu-PT4e | MPLBPM_02442 | BAC0215\|mdtG/yceE\|sp\|P25744\|MDTG_ECO | 84.328 | 402 | 60 | 1 | 2 | 403 | 5 | 403 | 0 | 660 | 98 | BAC0215\|mdtG/yceE\|sp\|P25744\|MDTG_ECO |
| 10466_chromosome | mdtK/ydhE | *Phytobacter ursingii* | Pu-PT4e | MPLBPM_01637 | BAC0218\|mdtK/ydhE\|sp\|P37340\|MDTK_ECO | 88.84 | 457 | 51 | 0 | 1 | 457 | 1 | 457 | 0 | 810 | 100 | BAC0218\|mdtK/ydhE\|sp\|P37340\|MDTK_ECOL |
| 10466_chromosome | mgtA | *Phytobacter ursingii* | Pu-PT4e | MPLBPM_04423 | BAC0087\|mgtA\|sp\|P0ABB8\|ATMA_ECOLI | 85.683 | 901 | 126 | 1 | 1 | 901 | 1 | 898 | 0 | 1607 | 100 | BAC0087\|mgtA\|sp\|P0ABB8\|ATMA_ECOLI |
| 10466_chromosome | mntH/yfeP | *Phytobacter ursingii* | Pu-PT4e | MPLBPM_00788 | BAC0251\|mntH/yfeP\|sp\|P0A769\|MNTH_ECO | 89.563 | 412 | 43 | 0 | 1 | 412 | 1 | 412 | 0 | 728 | 100 | BAC0251\|mntH/yfeP\|sp\|P0A769\|MNTH_ECOL |
| 10466_chromosome | mntP/yebN | *Phytobacter ursingii* | Pu-PT4e | MPLBPM_00382 | BAC0252\|mntP/yebN\|sp\|P76264\|MNTP_ECO | 84.409 | 186 | 29 | 0 | 1 | 186 | 1 | 186 | 3,61E-100 | 323 | 99 | BAC0252\|mntP/yebN\|sp\|P76264\|MNTP_ECO |
| 10466_chromosome | mntR | *Phytobacter ursingii* | Pu-PT4e | MPLBPM_00885 | BAC0253\|mntR\|sp\|P0A9F1\|MNTR_ECOLI | 88.235 | 153 | 17 | 1 | 1 | 152 | 1 | 153 | 2.04e-93 | 263 | 97 | BAC0253\|mntR\|sp\|P0A9F1\|MNTR_ECOLI |
| 10466_chromosome | modA | *Phytobacter ursingii* | Pu-PT4e | MPLBPM_04033 | BAC0609\|modA\|sp\|P37329\|MODA_ECOLI | 84.314 | 255 | 40 | 0 | 1 | 255 | 1 | 255 | 2,11E-145 | 443 | 99 | BAC0609\|modA\|sp\|P37329\|MODA_ECOLI |
| 10466_chromosome | modB | *Phytobacter ursingii* | Pu-PT4e | MPLBPM_04032 | BAC0610\|modB\|sp\|P0AF01\|MODB_ECOLI | 92.576 | 229 | 17 | 0 | 1 | 229 | 1 | 229 | 1,09E-125 | 391 | 100 | BAC0610\|modB\|sp\|P0AF01\|MODB_ECOLI |
| 10466_chromosome | modC | *Phytobacter ursingii* | Pu-PT4e | MPLBPM_04031 | BAC0611\|modC\|sp\|P09833\|MODC_ECOLI | 86.648 | 352 | 47 | 0 | 1 | 352 | 1 | 352 | 0 | 590 | 100 | BAC0611\|modC\|sp\|P09833\|MODC_ECOLI |
| 10466_chromosome | ncrA | *Phytobacter ursingii* | Pu-PT4e | MPLBPM_00420 | BAC0698\|ncrA\|tr\|Q1KLR2\|Q1KLR2_SERMA | 82.407 | 432 | 76 | 0 | 1 | 432 | 1 | 432 | 0 | 718 | 100 | BAC0698\|ncrA\|tr\|Q1KLR2\|Q1KLR2_SERMA |
| 10466_chromosome | ncrC | *Phytobacter ursingii* | Pu-PT4e | MPLBPM_00422 | BAC0265\|ncrC\|tr\|D5CKG5\|D5CKG5_ENTCC | 86.649 | 382 | 43 | 2 | 1 | 382 | 1 | 374 | 0 | 683 | 99 | BAC0265\|ncrC\|tr\|D5CKG5\|D5CKG5_ENTCC |
| 10466_chromosome | nfsA | *Phytobacter ursingii* | Pu-PT4e | MPLBPM_01307 | BAC0540\|nfsA\|sp\|P17117\|NFSA_ECOLI | 82.083 | 240 | 43 | 0 | 1 | 240 | 1 | 240 | 1,55E-129 | 402 | 100 | BAC0540\|nfsA\|sp\|P17117\|NFSA_ECOLI |
| 10466_chromosome | nikA | *Phytobacter ursingii* | Pu-PT4e | MPLBPM_01928 | BAC0270\|nikA\|sp\|P33590\|NIKA_ECOLI | 81.071 | 523 | 99 | 0 | 1 | 523 | 2 | 524 | 0 | 896 | 100 | BAC0270\|nikA\|sp\|P33590\|NIKA_ECOLI |
| 10466_chromosome | nikB | *Phytobacter ursingii* | Pu-PT4e | MPLBPM_01929 | BAC0271\|nikB\|sp\|P33591\|NIKB_ECOLI | 83.758 | 314 | 51 | 0 | 1 | 314 | 1 | 314 | 0 | 548 | 100 | BAC0271\|nikB\|sp\|P33591\|NIKB_ECOLI |
| 10466_chromosome | nikC | *Phytobacter ursingii* | Pu-PT4e | MPLBPM_01930 | BAC0272\|nikC\|sp\|P0AFA9\|NIKC_ECOLI | 84.477 | 277 | 43 | 0 | 1 | 277 | 1 | 277 | 2,11E-146 | 447 | 100 | BAC0272\|nikC\|sp\|P0AFA9\|NIKC_ECOLI |
| 10466_chromosome | nikR | *Phytobacter ursingii* | Pu-PT4e | MPLBPM_01933 | BAC0275\|nikR\|sp\|P0A6Z6\|NIKR_ECOLI | 84.848 | 132 | 20 | 0 | 1 | 132 | 1 | 132 | 1,48E-54 | 204 | 89 | BAC0275\|nikR\|sp\|P0A6Z6\|NIKR_ECOLI |
| 10466_chromosome | nirB | *Phytobacter ursingii* | Pu-PT4e | MPLBPM_00421 | BAC0277\|nirB\|tr\|Q6RUG2\|Q6RUG2_KLEOX | 85.393 | 89 | 13 | 0 | 1 | 89 | 1 | 89 | 6,43E-39 | 158 | 100 | BAC0277\|nirB\|tr\|Q6RUG2\|Q6RUG2_KLEOX |
| 10466_chromosome | ostA/lptD | *Phytobacter ursingii* | Pu-PT4e | MPLBPM_04558 | BAC0296\|ostA/lptD\|sp\|P31554\|LPTD_ECOLI | 82.015 | 784 | 137 | 3 | 9 | 788 | 1 | 784 | 0 | 1363 | 99 | BAC0296\|ostA/lptD\|sp\|P31554\|LPTD_ECOLI |
| 10466_chromosome | oxyRkp | *Phytobacter ursingii* | Pu-PT4e | MPLBPM_04288 | BAC0536\|oxyRkp\|tr\|C4WZN6\|C4WZN6_KLE | 97.705 | 305 | 7 | 0 | 1 | 305 | 1 | 305 | 0 | 611 | 100 | BAC0536\|oxyRkp\|tr\|C4WZN6\|C4WZN6_KLEP |
| 10466_chromosome | phoB | *Phytobacter ursingii* | Pu-PT4e | MPLBPM_04784 | BAC0530\|phoB\|tr\|C4X6T6\|C4X6T6_KLEPN | 90.541 | 222 | 21 | 0 | 1 | 222 | 15 | 236 | 3,08E-135 | 415 | 99 | BAC0530\|phoB\|tr\|C4X6T6\|C4X6T6_KLEPN |
| 10466_chromosome | phoR | *Phytobacter ursingii* | Pu-PT4e | MPLBPM_04783 | BAC0531\|phoR\|tr\|C4X6T5\|C4X6T5_KLEPN | 81.172 | 478 | 89 | 1 | 1 | 477 | 5 | 482 | 0 | 823 | 99 | BAC0531\|phoR\|tr\|C4X6T5\|C4X6T5_KLEPN |
| 10466_chromosome | pitA | *Phytobacter ursingii* | Pu-PT4e | MPLBPM_02719 | BAC0312\|pitA\|sp\|P0AFJ7\|PITA_ECOLI | 85.772 | 499 | 70 | 1 | 1 | 498 | 1 | 499 | 0 | 848 | 100 | BAC0312\|pitA\|sp\|P0AFJ7\|PITA_ECOLI |
| 10466_chromosome | pstA | *Phytobacter ursingii* | Pu-PT4e | MPLBPM_04680 | BAC0315\|pstA\|sp\|P07654\|PSTA_ECOLI | 91.186 | 295 | 26 | 0 | 1 | 295 | 1 | 295 | 0 | 541 | 100 | BAC0315\|pstA\|sp\|P07654\|PSTA_ECOLI |
| 10466_chromosome | pstB | *Phytobacter ursingii* | Pu-PT4e | MPLBPM_04681 | BAC0316\|pstB\|sp\|P0AAH0\|PSTB_ECOLI | 97.276 | 257 | 7 | 0 | 1 | 257 | 1 | 257 | 0 | 526 | 100 | BAC0316\|pstB\|sp\|P0AAH0\|PSTB_ECOLI |
| 10466_chromosome | pstC | *Phytobacter ursingii* | Pu-PT4e | MPLBPM_04679 | BAC0317\|pstC\|sp\|P0AGH8\|PSTC_ECOLI | 94.671 | 319 | 17 | 0 | 1 | 319 | 1 | 319 | 0 | 593 | 100 | BAC0317\|pstC\|sp\|P0AGH8\|PSTC_ECOLI |
| 10466_chromosome | pstS | *Phytobacter ursingii* | Pu-PT4e | MPLBPM_04678 | BAC0318\|pstS\|sp\|P0AG82\|PSTS_ECOLI | 87.861 | 346 | 42 | 0 | 1 | 346 | 1 | 346 | 0 | 602 | 100 | BAC0318\|pstS\|sp\|P0AG82\|PSTS_ECOLI |
| 10466_chromosome | rcnR/yohL | *Phytobacter ursingii* | Pu-PT4e | MPLBPM_02585 | BAC0332\|rcnR/yohL\|sp\|P64530\|RCNR_ECO | 87.778 | 90 | 11 | 0 | 1 | 90 | 1 | 90 | 2,35E-39 | 161 | 100 | BAC0332\|rcnR/yohL\|sp\|P64530\|RCNR_ECOL |
| 10466_chromosome | robA | *Phytobacter ursingii* | Pu-PT4e | MPLBPM_04621 | BAC0334\|robA\|sp\|P0ACI0\|ROB_ECOLI | 82.007 | 289 | 52 | 0 | 1 | 289 | 1 | 289 | 0 | 498 | 100 | BAC0334\|robA\|sp\|P0ACI0\|ROB_ECOLI |
| 10466_chromosome | rpoS | *Phytobacter ursingii* | Pu-PT4e | MPLBPM_02886 | BAC0335\|rpoS\|sp\|P35540\|RPOS_SHIFL | 98.788 | 330 | 4 | 0 | 1 | 330 | 1 | 330 | 0 | 652 | 100 | BAC0335\|rpoS\|sp\|P35540\|RPOS_SHIFL |
| 10466_chromosome | smdA | *Phytobacter ursingii* | Pu-PT4e | MPLBPM_04329 | BAC0353\|smdA\|tr\|A7VN01\|A7VN01_SERMA | 81.431 | 587 | 109 | 0 | 1 | 587 | 1 | 587 | 0 | 954 | 100 | BAC0353\|smdA\|tr\|A7VN01\|A7VN01_SERMA |
| 10466_chromosome | sodA | *Phytobacter ursingii* | Pu-PT4e | MPLBPM_04237 | BAC0368\|sodA\|sp\|P00448\|SODM_ECOLI | 97.087 | 206 | 6 | 0 | 1 | 206 | 1 | 206 | 1,32E-136 | 417 | 100 | BAC0368\|sodA\|sp\|P00448\|SODM_ECOLI |
| 10466_chromosome | sodB | *Phytobacter ursingii* | Pu-PT4e | MPLBPM_05233 | BAC0707\|sodB\|sp\|P0AGD3\|SODF_ECOLI | 90.674 | 193 | 18 | 0 | 1 | 193 | 1 | 193 | 4.61e-133 | 366 | 100 | BAC0707\|sodB\|sp\|P0AGD3\|SODF_ECOLI |
| 10466_chromosome | soxR | *Phytobacter ursingii* | Pu-PT4e | MPLBPM_03487 | BAC0370\|soxR\|sp\|P0ACS2\|SOXR_ECOLI | 90.132 | 152 | 15 | 0 | 1 | 152 | 1 | 152 | 3.24e-102 | 285 | 100 | BAC0370\|soxR\|sp\|P0ACS2\|SOXR_ECOLI |
| 10466_chromosome | soxS | *Phytobacter ursingii* | Pu-PT4e | MPLBPM_03488 | BAC0371\|soxS\|sp\|P0A9E2\|SOXS_ECOLI | 90.476 | 105 | 10 | 0 | 1 | 105 | 1 | 105 | 4.9e-69 | 197 | 98 | BAC0371\|soxS\|sp\|P0A9E2\|SOXS_ECOLI |
| 10466_chromosome | sugE | *Phytobacter ursingii* | Pu-PT4e | MPLBPM_04537 | BAC0378\|sugE\|sp\|P69937\|SUGE_ECOLI | 87.5 | 104 | 13 | 0 | 1 | 104 | 1 | 104 | 2.53e-59 | 172 | 99 | BAC0378\|sugE\|sp\|P69937\|SUGE_ECOLI |
| 10466_chromosome | tolC | *Phytobacter ursingii* | Pu-PT4e | MPLBPM_04496 | BAC0393\|tolC\|sp\|P02930\|TOLC_ECOLI | 86.777 | 484 | 60 | 2 | 1 | 480 | 1 | 484 | 0 | 823 | 99 | BAC0393\|tolC\|sp\|P02930\|TOLC_ECOLI |
| 10466_chromosome | ychH | *Phytobacter ursingii* | Pu-PT4e | MPLBPM_01207 | BAC0434\|ychH\|sp\|P0AB49\|YCHH_ECOLI | 86.957 | 92 | 11 | 1 | 1 | 91 | 1 | 92 | 1,89E-30 | 139 | 100 | BAC0434\|ychH\|sp\|P0AB49\|YCHH_ECOLI |
| 10466_chromosome | yieF | *Phytobacter ursingii* | Pu-PT4e | MPLBPM_04687 | BAC0541\|yieF\|sp\|P0AGE6\|YIEF_ECOLI | 83.422 | 187 | 31 | 0 | 1 | 187 | 1 | 187 | 8,88E-103 | 327 | 99 | BAC0541\|yieF\|sp\|P0AGE6\|YIEF_ECOLI |
| 10466_chromosome | zntR/yhdM | *Phytobacter ursingii* | Pu-PT4e | MPLBPM_02780 | BAC0462\|zntR/yhdM\|sp\|P0ACS5\|ZNTR_ECO | 86.429 | 140 | 19 | 0 | 1 | 140 | 1 | 140 | 8.27e-91 | 255 | 99 | BAC0462\|zntR/yhdM\|sp\|P0ACS5\|ZNTR_ECO |
| 10466_chromosome | znuB/yebI | *Phytobacter ursingii* | Pu-PT4e | MPLBPM_02921 | BAC0464\|znuB/yebI\|sp\|P39832\|ZNUB_ECOL | 92.337 | 261 | 20 | 0 | 1 | 261 | 1 | 261 | 7,69E-158 | 475 | 100 | BAC0464\|znuB/yebI\|sp\|P39832\|ZNUB_ECOLI |
| 10466_chromosome | znuC/yebM | *Phytobacter ursingii* | Pu-PT4e | MPLBPM_02922 | BAC0465\|znuC/yebM\|sp\|P0A9X1\|ZNUC_EC | 88 | 250 | 30 | 0 | 1 | 250 | 1 | 250 | 6,78E-149 | 449 | 99 | BAC0465\|znuC/yebM\|sp\|P0A9X1\|ZNUC_ECO |
| 10466_chromosome | zraR/hydH | *Phytobacter ursingii* | Pu-PT4e | MPLBPM_01939 | BAC0467\|zraR/hydH\|sp\|P14375\|ZRAR_ECO | 82.432 | 444 | 74 | 2 | 1 | 443 | 1 | 441 | 0 | 736 | 100 | BAC0467\|zraR/hydH\|sp\|P14375\|ZRAR_ECOL |
| 10466_chromosome | zupT/ygiE | *Phytobacter ursingii* | Pu-PT4e | MPLBPM_04500 | BAC0469\|zupT/ygiE\|sp\|P0A8H3\|ZUPT_ECO | 88.803 | 259 | 27 | 1 | 1 | 259 | 1 | 257 | 1,59E-140 | 431 | 100 | BAC0469\|zupT/ygiE\|sp\|P0A8H3\|ZUPT_ECOL |
| 10466_chromosome | zur/yjbK | *Phytobacter ursingii* | Pu-PT4e | MPLBPM_03505 | BAC0470\|zur/yjbK\|sp\|P0AC51\|ZUR_ECOLI | 88.304 | 171 | 20 | 0 | 1 | 171 | 1 | 171 | 1.9e-114 | 317 | 100 | BAC0470\|zur/yjbK\|sp\|P0AC51\|ZUR_ECOLI |
| 11020_chromosome | acrA | *Phytobacter diazotrophicus* | Pd-PT1 | EMLPKC_04441 | BAC0005\|acrA\|sp\|P0AE06\|ACRA_ECOLI | 84.171 | 398 | 62 | 1 | 1 | 398 | 1 | 397 | 0 | 642 | 100 | BAC0005\|acrA\|sp\|P0AE06\|ACRA_ECOLI |
| 11020_chromosome | acrB | *Phytobacter diazotrophicus* | Pd-PT1 | EMLPKC_04442 | BAC0006\|acrB\|sp\|P31224\|ACRB_ECOLI | 89.228 | 1049 | 113 | 0 | 1 | 1049 | 1 | 1049 | 0 | 1907 | 100 | BAC0006\|acrB\|sp\|P31224\|ACRB_ECOLI |
| 11020_chromosome | acrD | *Phytobacter diazotrophicus* | Pd-PT1 | EMLPKC_01455 | BAC0563\|acrD\|tr\|Q8ZN77\|Q8ZN77_SALTY | 90.725 | 1035 | 96 | 0 | 1 | 1035 | 1 | 1035 | 0 | 1945 | 99 | BAC0563\|acrD\|tr\|Q8ZN77\|Q8ZN77_SALTY |
| 11020_chromosome | actP/yjcG | *Phytobacter diazotrophicus* | Pd-PT1 | EMLPKC_05288 | BAC0564\|actP/yjcG\|sp\|P32705\|ACTP_ECOL | 90.71 | 549 | 51 | 0 | 1 | 549 | 1 | 549 | 0 | 1009 | 100 | BAC0564\|actP/yjcG\|sp\|P32705\|ACTP_ECOLI |
| 11020_chromosome | arsB | *Phytobacter diazotrophicus* | Pd-PT1 | EMLPKC_03039 | BAC0577\|arsB\|sp\|P74985\|ARSB_YEREN | 90.443 | 429 | 41 | 0 | 1 | 429 | 1 | 429 | 0 | 769 | 100 | BAC0577\|arsB\|sp\|P74985\|ARSB_YEREN |
| 11020_chromosome | arsC | *Phytobacter diazotrophicus* | Pd-PT1 | EMLPKC_02513 | BAC0584\|arsC\|sp\|O50595\|ARSC_ACIMA | 92.199 | 141 | 11 | 0 | 1 | 141 | 1 | 141 | 3,26E-80 | 269 | 100 | BAC0584\|arsC\|sp\|O50595\|ARSC_ACIMA |
| 11020_chromosome | arsC | *Phytobacter diazotrophicus* | Pd-PT1 | EMLPKC_03040 | BAC0584\|arsC\|sp\|O50595\|ARSC_ACIMA | 83.688 | 141 | 23 | 0 | 1 | 141 | 1 | 141 | 3,01E-75 | 256 | 100 | BAC0584\|arsC\|sp\|O50595\|ARSC_ACIMA |
| 11020_chromosome | arsH | *Phytobacter diazotrophicus* | Pd-PT1 | EMLPKC_03037 | BAC0034\|arsH\|tr\|E8PS81\|E8PS81_YERPE | 92.241 | 232 | 18 | 0 | 1 | 232 | 1 | 232 | 7,10E-150 | 450 | 100 | BAC0034\|arsH\|tr\|E8PS81\|E8PS81_YERPE |
| 11020_chromosome | arsR | *Phytobacter diazotrophicus* | Pd-PT1 | EMLPKC_03038 | BAC0588\|arsR\|tr\|P74986\|P74986_YEREN | 82.178 | 101 | 17 | 1 | 1 | 100 | 1 | 101 | 9.43e-59 | 172 | 94 | BAC0588\|arsR\|tr\|P74986\|P74986_YEREN |
| 11020_chromosome | baeR | *Phytobacter diazotrophicus* | Pd-PT1 | EMLPKC_01792 | BAC0039\|baeR\|sp\|P69228\|BAER_ECOLI | 93.75 | 240 | 15 | 0 | 1 | 240 | 1 | 240 | 7,63E-154 | 461 | 100 | BAC0039\|baeR\|sp\|P69228\|BAER_ECOLI |
| 11020_chromosome | bcr | *Phytobacter diazotrophicus* | Pd-PT1 | EMLPKC_01685 | BAC0041\|bcr\|sp\|P28246\|BCR_ECOLI | 85.859 | 396 | 56 | 0 | 1 | 396 | 1 | 396 | 0 | 662 | 99 | BAC0041\|bcr\|sp\|P28246\|BCR_ECOLI |
| 11020_chromosome | bhsA/ycfR/com | *Phytobacter diazotrophicus* | Pd-PT1 | EMLPKC_02168 | BAC0049\|bhsA/ycfR/comC\|sp\|P0AB40\|BHSA | 81.176 | 85 | 16 | 0 | 1 | 85 | 1 | 85 | 2,21E-31 | 141 | 100 | BAC0049\|bhsA/ycfR/comC\|sp\|P0AB40\|BHSA_ |
| 11020_chromosome | copA | *Phytobacter diazotrophicus* | Pd-PT1 | EMLPKC_04419 | BAC0725\|copA\|sp\|Q59385\|COPA_ECOLI | 85.252 | 834 | 122 | 1 | 1 | 833 | 1 | 834 | 0 | 1394 | 100 | BAC0725\|copA\|sp\|Q59385\|COPA_ECOLI |
| 11020_chromosome | corA | *Phytobacter diazotrophicus* | Pd-PT1 | EMLPKC_05461 | BAC0641\|corA\|sp\|P0A2R8\|CORA_SALTY | 95.253 | 316 | 15 | 0 | 1 | 316 | 1 | 316 | 0 | 616 | 100 | BAC0641\|corA\|sp\|P0A2R8\|CORA_SALTY |

| | | | | | | | | | | | | | | | | | | |
|---|---|---|---|---|---|---|---|---|---|---|---|---|---|---|---|---|---|---|
| 11020_chromosome | corC | *Phytobacter diazotrophicus* | Pd-PT1 | | EMLPKC_03988 | BAC0088\|corC\|sp\|P0A2L3\|CORC_SALTY | 93.836 | 292 | 17 | 1 | 1 | 291 | 1 | 292 | 0 | 529 | 100 | BAC0088\|corC\|sp\|P0A2L3\|CORC_SALTY |
| 11020_chromosome | corD | *Phytobacter diazotrophicus* | Pd-PT1 | | EMLPKC_04864 | BAC0644\|corD\|sp\|Q56017\|APAG_SALTY | 84.8 | 125 | 19 | 0 | 1 | 125 | 1 | 125 | 2.34e-77 | 220 | 100 | BAC0644\|corD\|sp\|Q56017\|APAG_SALTY |
| 11020_chromosome | cpxA | *Phytobacter diazotrophicus* | Pd-PT1 | | EMLPKC_05582 | BAC0532\|cpxA\|tr\|C4WZK5\|C4WZK5_KLEPN | 94.53 | 457 | 25 | 0 | 1 | 457 | 1 | 457 | 0 | 822 | 100 | BAC0532\|cpxA\|tr\|C4WZK5\|C4WZK5_KLEPN |
| 11020_chromosome | cpxR | *Phytobacter diazotrophicus* | Pd-PT1 | | EMLPKC_05581 | BAC0533\|cpxR\|tr\|C4WZK6\|C4WZK6_KLEPN | 96.121 | 232 | 9 | 0 | 1 | 232 | 1 | 232 | 4.62e-155 | 425 | 100 | BAC0533\|cpxR\|tr\|C4WZK6\|C4WZK6_KLEPN |
| 11020_chromosome | cueR/ybbI | *Phytobacter diazotrophicus* | Pd-PT1 | | EMLPKC_04377 | BAC0105\|cueR/ybbI\|sp\|P0A9G4\|CUER_ECO | 84.328 | 134 | 21 | 0 | 1 | 134 | 1 | 134 | 2.71e-86 | 243 | 97 | BAC0105\|cueR/ybbI\|sp\|P0A9G4\|CUER_ECOL |
| 11020_chromosome | cutA | *Phytobacter diazotrophicus* | Pd-PT1 | | EMLPKC_05200 | BAC0113\|cutA\|sp\|P69488\|CUTA_ECOLI | 80.392 | 102 | 20 | 0 | 6 | 107 | 11 | 112 | 8.94e-61 | 177 | 95 | BAC0113\|cutA\|sp\|P69488\|CUTA_ECOLI |
| 11020_chromosome | cutE/lnt | *Phytobacter diazotrophicus* | Pd-PT1 | | EMLPKC_03989 | BAC0115\|cutE/lnt\|sp\|P23930\|LNT_ECOLI | 83.398 | 512 | 85 | 0 | 1 | 512 | 1 | 512 | 0 | 882 | 100 | BAC0115\|cutE/lnt\|sp\|P23930\|LNT_ECOLI |
| 11020_chromosome | dsbA | *Phytobacter diazotrophicus* | Pd-PT1 | | EMLPKC_05642 | BAC0136\|dsbA\|sp\|P0AEG4\|DSBA_ECOLI | 80.769 | 208 | 39 | 1 | 1 | 207 | 1 | 208 | 3,51E-114 | 360 | 100 | BAC0136\|dsbA\|sp\|P0AEG4\|DSBA_ECOLI |
| 11020_chromosome | dsbB | *Phytobacter diazotrophicus* | Pd-PT1 | | EMLPKC_03324 | BAC0137\|dsbB\|sp\|P0A6M2\|DSBB_ECOLI | 82.955 | 176 | 30 | 0 | 1 | 176 | 1 | 176 | 1.18e-112 | 313 | 100 | BAC0137\|dsbB\|sp\|P0A6M2\|DSBB_ECOLI |
| 11020_chromosome | dsbC | *Phytobacter diazotrophicus* | Pd-PT1 | | EMLPKC_00953 | BAC0138\|dsbC\|sp\|P0AEG6\|DSBC_ECOLI | 82.278 | 237 | 41 | 1 | 1 | 237 | 1 | 236 | 5,42E-135 | 412 | 100 | BAC0138\|dsbC\|sp\|P0AEG6\|DSBC_ECOLI |
| 11020_chromosome | emmdR | *Phytobacter diazotrophicus* | Pd-PT1 | | EMLPKC_01919 | BAC0146\|emmdR\|tr\|D5CJ69\|D5CJ69_ENTC | 89.542 | 459 | 48 | 0 | 1 | 459 | 1 | 459 | 0 | 825 | 99 | BAC0146\|emmdR\|tr\|D5CJ69\|D5CJ69_ENTCC |
| 11020_chromosome | emrA | *Phytobacter diazotrophicus* | Pd-PT1 | | EMLPKC_01221 | BAC0147\|emrA\|sp\|P27303\|EMRA_ECOLI | 83.077 | 390 | 66 | 0 | 1 | 390 | 1 | 390 | 0 | 659 | 100 | BAC0147\|emrA\|sp\|P27303\|EMRA_ECOLI |
| 11020_chromosome | emrB | *Phytobacter diazotrophicus* | Pd-PT1 | | EMLPKC_01220 | BAC0148\|emrB\|sp\|P0AEJ0\|EMRB_ECOLI | 94.024 | 502 | 30 | 0 | 1 | 502 | 1 | 502 | 0 | 939 | 98 | BAC0148\|emrB\|sp\|P0AEJ0\|EMRB_ECOLI |
| 11020_chromosome | emrD | *Phytobacter diazotrophicus* | Pd-PT1 | | EMLPKC_00027 | BAC0149\|emrD\|sp\|P31442\|EMRD_ECOLI | 82.308 | 390 | 69 | 0 | 1 | 390 | 1 | 390 | 0 | 566 | 94 | BAC0149\|emrD\|sp\|P31442\|EMRD_ECOLI |
| 11020_chromosome | emrR | *Phytobacter diazotrophicus* | Pd-PT1 | | EMLPKC_01222 | BAC0559\|emrR\|sp\|P0ACR9\|MPRA_ECOLI | 91.429 | 175 | 15 | 0 | 1 | 175 | 1 | 175 | 1,52E-105 | 335 | 99 | BAC0559\|emrR\|sp\|P0ACR9\|MPRA_ECOLI |
| 11020_chromosome | fabI | *Phytobacter diazotrophicus* | Pd-PT1 | | EMLPKC_02614 | BAC0156\|fabI\|sp\|P0AEK4\|FABI_ECOLI | 93.893 | 262 | 16 | 0 | 1 | 262 | 1 | 262 | 0 | 510 | 100 | BAC0156\|fabI\|sp\|P0AEK4\|FABI_ECOLI |
| 11020_chromosome | fieF/yiip | *Phytobacter diazotrophicus* | Pd-PT1 | | EMLPKC_05579 | BAC0167\|fieF/yiip\|sp\|P69380\|FIEF_ECOLI | 88.356 | 292 | 34 | 0 | 1 | 292 | 1 | 292 | 0 | 516 | 99 | BAC0167\|fieF/yiip\|sp\|P69380\|FIEF_ECOLI |
| 11020_chromosome | glpF | *Phytobacter diazotrophicus* | Pd-PT1 | | EMLPKC_05566 | BAC0181\|glpF\|sp\|P0AER0\|GLPF_ECOLI | 89.362 | 282 | 29 | 1 | 1 | 282 | 1 | 281 | 0 | 515 | 100 | BAC0181\|glpF\|sp\|P0AER0\|GLPF_ECOLI |
| 11020_chromosome | ibpA | *Phytobacter diazotrophicus* | Pd-PT1 | | EMLPKC_00017 | BAC0194\|ibpA\|sp\|P0C054\|IBPA_ECOLI | 94.161 | 137 | 8 | 0 | 1 | 137 | 1 | 137 | 9,34E-80 | 265 | 100 | BAC0194\|ibpA\|sp\|P0C054\|IBPA_ECOLI |
| 11020_chromosome | ibpB | *Phytobacter diazotrophicus* | Pd-PT1 | | EMLPKC_00018 | BAC0195\|ibpB\|sp\|P0C058\|IBPB_ECOLI | 80.986 | 142 | 27 | 0 | 1 | 142 | 1 | 142 | 2,54E-70 | 244 | 100 | BAC0195\|ibpB\|sp\|P0C058\|IBPB_ECOLI |
| 11020_chromosome | iclR | *Phytobacter diazotrophicus* | Pd-PT1 | | EMLPKC_05360 | BAC0196\|iclR\|sp\|P16528\|ICLR_ECOLI | 87.591 | 274 | 34 | 0 | 1 | 274 | 1 | 274 | 0 | 497 | 99 | BAC0196\|iclR\|sp\|P16528\|ICLR_ECOLI |
| 11020_chromosome | kexD | *Phytobacter diazotrophicus* | Pd-PT1 | | EMLPKC_02435 | BAC0492\|kexD\|tr\|A6TA71\|A6TA71_KLEP7 | 85.921 | 1037 | 146 | 0 | 1 | 1037 | 1 | 1037 | 0 | 1835 | 99 | BAC0492\|kexD\|tr\|A6TA71\|A6TA71_KLEP7 |
| 11020_chromosome | kpnE | *Phytobacter diazotrophicus* | Pd-PT1 | | EMLPKC_02533 | BAC0476\|kpnE\|tr\|C4X7Z3\|C4X7Z3_KLEPN | 81.667 | 120 | 22 | 0 | 1 | 120 | 1 | 120 | 1.63e-65 | 189 | 100 | BAC0476\|kpnE\|tr\|C4X7Z3\|C4X7Z3_KLEPN |
| 11020_chromosome | kpnF | *Phytobacter diazotrophicus* | Pd-PT1 | | EMLPKC_02534 | BAC0477\|kpnF\|tr\|C4X7Z4\|C4X7Z4_KLEPN | 83.486 | 109 | 18 | 0 | 1 | 109 | 1 | 109 | 6.4e-63 | 182 | 100 | BAC0477\|kpnF\|tr\|C4X7Z4\|C4X7Z4_KLEPN |
| 11020_chromosome | kpnO | *Phytobacter diazotrophicus* | Pd-PT1 | | EMLPKC_01666 | BAC0529\|kpnO\|tr\|C4XBC3\|C4XBC3_KLEPN | 82.4 | 375 | 54 | 3 | 1 | 373 | 1 | 365 | 0 | 606 | 100 | BAC0529\|kpnO\|tr\|C4XBC3\|C4XBC3_KLEPN |
| 11020_chromosome | marA | *Phytobacter diazotrophicus* | Pd-PT1 | | EMLPKC_02925 | BAC0560\|marA\|sp\|P0ACH5\|MARA_ECOLI | 92.126 | 127 | 10 | 0 | 1 | 127 | 1 | 127 | 2,63E-71 | 245 | 100 | BAC0560\|marA\|sp\|P0ACH5\|MARA_ECOLI |
| 11020_chromosome | marR | *Phytobacter diazotrophicus* | Pd-PT1 | | EMLPKC_02924 | BAC0561\|marR\|sp\|P27245\|MARR_ECOLI | 86.806 | 144 | 19 | 0 | 11 | 154 | 1 | 144 | 8.17e-94 | 263 | 94 | BAC0561\|marR\|sp\|P27245\|MARR_ECOLI |
| 11020_chromosome | mdfA/cmr | *Phytobacter diazotrophicus* | Pd-PT1 | | EMLPKC_03788 | BAC0208\|mdfA/cmr\|sp\|P0AEY8\|MDFA_ECO | 87.286 | 409 | 52 | 0 | 1 | 409 | 1 | 409 | 0 | 716 | 99 | BAC0208\|mdfA/cmr\|sp\|P0AEY8\|MDFA_ECOL |
| 11020_chromosome | mdtB/yegN | *Phytobacter diazotrophicus* | Pd-PT1 | | EMLPKC_01796 | BAC0211\|mdtB/yegN\|sp\|P76398\|MDTB_ECO | 90.192 | 1040 | 102 | 0 | 1 | 1040 | 1 | 1040 | 0 | 1837 | 100 | BAC0211\|mdtB/yegN\|sp\|P76398\|MDTB_ECOL |
| 11020_chromosome | mdtC/yegO | *Phytobacter diazotrophicus* | Pd-PT1 | | EMLPKC_01795 | BAC0212\|mdtC/yegO\|sp\|P76399\|MDTC_ECO | 89.561 | 1025 | 107 | 0 | 1 | 1025 | 1 | 1025 | 0 | 1819 | 100 | BAC0212\|mdtC/yegO\|sp\|P76399\|MDTC_ECO |
| 11020_chromosome | mdtG/yceE | *Phytobacter diazotrophicus* | Pd-PT1 | | EMLPKC_02105 | BAC0215\|mdtG/yceE\|sp\|P25744\|MDTG_ECO | 83.168 | 404 | 68 | 0 | 2 | 405 | 5 | 408 | 0 | 660 | 99 | BAC0215\|mdtG/yceE\|sp\|P25744\|MDTG_ECO |
| 11020_chromosome | mdtK/ydhE | *Phytobacter diazotrophicus* | Pd-PT1 | | EMLPKC_02333 | BAC0218\|mdtK/ydhE\|sp\|P37340\|MDTK_ECO | 89.278 | 457 | 49 | 0 | 1 | 457 | 1 | 457 | 0 | 814 | 100 | BAC0218\|mdtK/ydhE\|sp\|P37340\|MDTK_ECOL |
| 11020_chromosome | mgtA | *Phytobacter diazotrophicus* | Pd-PT1 | | EMLPKC_05072 | BAC0087\|mgtA\|sp\|P0ABB8\|ATMA_ECOLI | 85.128 | 901 | 131 | 1 | 1 | 901 | 1 | 898 | 0 | 1600 | 100 | BAC0087\|mgtA\|sp\|P0ABB8\|ATMA_ECOLI |
| 11020_chromosome | mntH/yfeP | *Phytobacter diazotrophicus* | Pd-PT1 | | EMLPKC_01496 | BAC0251\|mntH/yfeP\|sp\|P0A769\|MNTH_ECO | 90.291 | 412 | 40 | 0 | 1 | 412 | 1 | 412 | 0 | 731 | 100 | BAC0251\|mntH/yfeP\|sp\|P0A769\|MNTH_ECOL |
| 11020_chromosome | mntP/yebN | *Phytobacter diazotrophicus* | Pd-PT1 | | EMLPKC_03351 | BAC0252\|mntP/yebN\|sp\|P76264\|MNTP_ECO | 82.796 | 186 | 32 | 0 | 1 | 186 | 1 | 186 | 2.72e-113 | 316 | 99 | BAC0252\|mntP/yebN\|sp\|P76264\|MNTP_ECO |
| 11020_chromosome | mntR | *Phytobacter diazotrophicus* | Pd-PT1 | | EMLPKC_03847 | BAC0253\|mntR\|sp\|P0A9F1\|MNTR_ECOLI | 89.542 | 153 | 15 | 1 | 1 | 152 | 1 | 153 | 6,73E-81 | 269 | 97 | BAC0253\|mntR\|sp\|P0A9F1\|MNTR_ECOLI |
| 11020_chromosome | modA | *Phytobacter diazotrophicus* | Pd-PT1 | | EMLPKC_03905 | BAC0609\|modA\|sp\|P37329\|MODA_ECOLI | 83.529 | 255 | 42 | 0 | 1 | 255 | 1 | 255 | 6.3e-160 | 439 | 99 | BAC0609\|modA\|sp\|P37329\|MODA_ECOLI |
| 11020_chromosome | modB | *Phytobacter diazotrophicus* | Pd-PT1 | | EMLPKC_03904 | BAC0610\|modB\|sp\|P0AF01\|MODB_ECOLI | 91.703 | 229 | 19 | 0 | 1 | 229 | 1 | 229 | 1.23e-140 | 388 | 100 | BAC0610\|modB\|sp\|P0AF01\|MODB_ECOLI |
| 11020_chromosome | modC | *Phytobacter diazotrophicus* | Pd-PT1 | | EMLPKC_03903 | BAC0611\|modC\|sp\|P09833\|MODC_ECOLI | 85.795 | 352 | 50 | 0 | 1 | 352 | 1 | 352 | 0 | 583 | 100 | BAC0611\|modC\|sp\|P09833\|MODC_ECOLI |
| 11020_chromosome | modE | *Phytobacter diazotrophicus* | Pd-PT1 | | EMLPKC_03908 | BAC0608\|modE\|sp\|P0A9G8\|MODE_ECOLI | 82.061 | 262 | 47 | 0 | 1 | 262 | 1 | 262 | 1.69e-141 | 393 | 100 | BAC0608\|modE\|sp\|P0A9G8\|MODE_ECOLI |
| 11020_chromosome | nfsA | *Phytobacter diazotrophicus* | Pd-PT1 | | EMLPKC_03772 | BAC0540\|nfsA\|sp\|P17117\|NFSA_ECOLI | 81.667 | 240 | 44 | 0 | 1 | 240 | 1 | 240 | 3,13E-128 | 398 | 100 | BAC0540\|nfsA\|sp\|P17117\|NFSA_ECOLI |
| 11020_chromosome | nikA | *Phytobacter diazotrophicus* | Pd-PT1 | | EMLPKC_00321 | BAC0270\|nikA\|sp\|P33590\|NIKA_ECOLI | 80.88 | 523 | 100 | 0 | 1 | 523 | 2 | 524 | 0 | 899 | 100 | BAC0270\|nikA\|sp\|P33590\|NIKA_ECOLI |
| 11020_chromosome | nikB | *Phytobacter diazotrophicus* | Pd-PT1 | | EMLPKC_00320 | BAC0271\|nikB\|sp\|P33591\|NIKB_ECOLI | 84.076 | 314 | 50 | 0 | 1 | 314 | 1 | 314 | 0 | 548 | 100 | BAC0271\|nikB\|sp\|P33591\|NIKB_ECOLI |
| 11020_chromosome | nikC | *Phytobacter diazotrophicus* | Pd-PT1 | | EMLPKC_00319 | BAC0272\|nikC\|sp\|P0AFA9\|NIKC_ECOLI | 84.477 | 277 | 43 | 0 | 1 | 277 | 1 | 277 | 5.59e-163 | 449 | 100 | BAC0272\|nikC\|sp\|P0AFA9\|NIKC_ECOLI |
| 11020_chromosome | nikR | *Phytobacter diazotrophicus* | Pd-PT1 | | EMLPKC_00316 | BAC0275\|nikR\|sp\|P0A6Z6\|NIKR_ECOLI | 81.818 | 132 | 24 | 0 | 1 | 132 | 1 | 132 | 2.55e-68 | 198 | 89 | BAC0275\|nikR\|sp\|P0A6Z6\|NIKR_ECOLI |
| 11020_chromosome | oqxA | *Phytobacter diazotrophicus* | Pd-PT1 | | EMLPKC_03215 | BAC0294\|oqxA\|tr\|Q69HW3\|Q69HW3_ECOLX | 90.537 | 391 | 37 | 0 | 1 | 391 | 1 | 391 | 0 | 684 | 100 | BAC0294\|oqxA\|tr\|Q69HW3\|Q69HW3_ECOLX |
| 11020_chromosome | oqxB | *Phytobacter diazotrophicus* | Pd-PT1 | | EMLPKC_03216 | BAC0295\|oqxB\|tr\|Q69HW2\|Q69HW2_ECOLX | 96.952 | 1050 | 32 | 0 | 1 | 1050 | 1 | 1050 | 0 | 2056 | 100 | BAC0295\|oqxB\|tr\|Q69HW2\|Q69HW2_ECOLX |
| 11020_chromosome | ostA/lptD | *Phytobacter diazotrophicus* | Pd-PT1 | | EMLPKC_04860 | BAC0296\|ostA/lptD\|sp\|P31554\|LPTD_ECOLI | 82.398 | 784 | 134 | 3 | 9 | 788 | 1 | 784 | 0 | 1366 | 99 | BAC0296\|ostA/lptD\|sp\|P31554\|LPTD_ECOLI |
| 11020_chromosome | oxyRkp | *Phytobacter diazotrophicus* | Pd-PT1 | | EMLPKC_05529 | BAC0536\|oxyRkp\|tr\|C4WZN6\|C4WZN6_KLE | 97.705 | 305 | 7 | 0 | 1 | 305 | 1 | 305 | 0 | 611 | 100 | BAC0536\|oxyRkp\|tr\|C4WZN6\|C4WZN6_KLEP |
| 11020_chromosome | pcoA | *Phytobacter diazotrophicus* | Pd-PT1 | | EMLPKC_02040 | BAC0303\|pcoA\|sp\|Q47452\|PCOA_ECOLX | 100 | 605 | 0 | 0 | 1 | 605 | 1 | 605 | 0 | 1255 | 100 | BAC0303\|pcoA\|sp\|Q47452\|PCOA_ECOLX |
| 11020_chromosome | pcoB | *Phytobacter diazotrophicus* | Pd-PT1 | | EMLPKC_02041 | BAC0304\|pcoB\|sp\|Q47453\|PCOB_ECOLX | 100 | 296 | 0 | 0 | 3 | 298 | 1 | 296 | 0 | 609 | 99 | BAC0304\|pcoB\|sp\|Q47453\|PCOB_ECOLX |
| 11020_chromosome | pcoC | *Phytobacter diazotrophicus* | Pd-PT1 | | EMLPKC_02042 | BAC0305\|pcoC\|sp\|Q47454\|PCOC_ECOLX | 100 | 126 | 0 | 0 | 1 | 126 | 1 | 126 | 1,04E-75 | 256 | 100 | BAC0305\|pcoC\|sp\|Q47454\|PCOC_ECOLX |
| 11020_chromosome | pcoD | *Phytobacter diazotrophicus* | Pd-PT1 | | EMLPKC_02043 | BAC0306\|pcoD\|sp\|Q47455\|PCOD_ECOLX | 99.676 | 309 | 1 | 0 | 1 | 309 | 1 | 309 | 0 | 611 | 100 | BAC0306\|pcoD\|sp\|Q47455\|PCOD_ECOLX |
| 11020_chromosome | pcoE | *Phytobacter diazotrophicus* | Pd-PT1 | | EMLPKC_02046 | BAC0307\|pcoE\|sp\|Q47459\|PCOE_ECOLX | 90.972 | 144 | 13 | 0 | 1 | 144 | 1 | 144 | 1.94e-83 | 237 | 100 | BAC0307\|pcoE\|sp\|Q47459\|PCOE_ECOLX |
| 11020_chromosome | pcoR | *Phytobacter diazotrophicus* | Pd-PT1 | | EMLPKC_02044 | BAC0308\|pcoR\|sp\|Q47456\|PCOR_ECOLX | 99.558 | 226 | 1 | 0 | 1 | 226 | 1 | 226 | 4.31e-167 | 455 | 100 | BAC0308\|pcoR\|sp\|Q47456\|PCOR_ECOLX |
| 11020_chromosome | pcoS | *Phytobacter diazotrophicus* | Pd-PT1 | | EMLPKC_02045 | BAC0309\|pcoS\|sp\|Q47457\|PCOS_ECOLX | 98.712 | 466 | 6 | 0 | 1 | 466 | 1 | 466 | 0 | 945 | 100 | BAC0309\|pcoS\|sp\|Q47457\|PCOS_ECOLX |
| 11020_chromosome | phoB | *Phytobacter diazotrophicus* | Pd-PT1 | | EMLPKC_02186 | BAC0530\|phoB\|tr\|C4X6T6\|C4X6T6_KLEPN | 90.991 | 222 | 20 | 0 | 1 | 222 | 15 | 236 | 3,26E-136 | 417 | 99 | BAC0530\|phoB\|tr\|C4X6T6\|C4X6T6_KLEPN |
| 11020_chromosome | phoR | *Phytobacter diazotrophicus* | Pd-PT1 | | EMLPKC_02185 | BAC0531\|phoR\|tr\|C4X6T5\|C4X6T5_KLEPN | 81.59 | 478 | 87 | 1 | 1 | 477 | 5 | 482 | 0 | 827 | 99 | BAC0531\|phoR\|tr\|C4X6T5\|C4X6T5_KLEPN |
| 11020_chromosome | pitA | *Phytobacter diazotrophicus* | Pd-PT1 | | EMLPKC_00269 | BAC0312\|pitA\|sp\|P0AFJ7\|PITA_ECOLI | 85.972 | 499 | 69 | 1 | 1 | 498 | 1 | 499 | 0 | 844 | 100 | BAC0312\|pitA\|sp\|P0AFJ7\|PITA_ECOLI |
| 11020_chromosome | pstA | *Phytobacter diazotrophicus* | Pd-PT1 | | EMLPKC_05683 | BAC0315\|pstA\|sp\|P07654\|PSTA_ECOLI | 91.525 | 295 | 25 | 0 | 1 | 295 | 1 | 295 | 0 | 544 | 100 | BAC0315\|pstA\|sp\|P07654\|PSTA_ECOLI |
| 11020_chromosome | pstB | *Phytobacter diazotrophicus* | Pd-PT1 | | EMLPKC_05684 | BAC0316\|pstB\|sp\|P0AAH0\|PSTB_ECOLI | 97.276 | 257 | 7 | 0 | 1 | 257 | 1 | 257 | 0 | 526 | 100 | BAC0316\|pstB\|sp\|P0AAH0\|PSTB_ECOLI |
| 11020_chromosome | pstC | *Phytobacter diazotrophicus* | Pd-PT1 | | EMLPKC_05682 | BAC0317\|pstC\|sp\|P0AGH8\|PSTC_ECOLI | 94.984 | 319 | 16 | 0 | 1 | 319 | 1 | 319 | 0 | 594 | 100 | BAC0317\|pstC\|sp\|P0AGH8\|PSTC_ECOLI |
| 11020_chromosome | pstS | *Phytobacter diazotrophicus* | Pd-PT1 | | EMLPKC_05681 | BAC0318\|pstS\|sp\|P0AG82\|PSTS_ECOLI | 87.861 | 346 | 42 | 0 | 1 | 346 | 1 | 346 | 0 | 602 | 100 | BAC0318\|pstS\|sp\|P0AG82\|PSTS_ECOLI |
| 11020_chromosome | rcnR/yohL | *Phytobacter diazotrophicus* | Pd-PT1 | | EMLPKC_01345 | BAC0332\|rcnR/yohL\|sp\|P64530\|RCNR_ECO | 87.778 | 90 | 11 | 0 | 1 | 90 | 1 | 90 | 2,23E-39 | 161 | 100 | BAC0332\|rcnR/yohL\|sp\|P64530\|RCNR_ECOL |
| 11020_chromosome | robA | *Phytobacter diazotrophicus* | Pd-PT1 | | EMLPKC_04928 | BAC0334\|robA\|sp\|P0ACI0\|ROB_ECOLI | 81.315 | 289 | 54 | 0 | 1 | 289 | 1 | 289 | 2,26E-164 | 494 | 100 | BAC0334\|robA\|sp\|P0ACI0\|ROB_ECOLI |
| 11020_chromosome | rpoS | *Phytobacter diazotrophicus* | Pd-PT1 | | EMLPKC_01127 | BAC0335\|rpoS\|sp\|P35540\|RPOS_SHIFL | 98.788 | 330 | 4 | 0 | 1 | 330 | 1 | 330 | 0 | 652 | 100 | BAC0335\|rpoS\|sp\|P35540\|RPOS_SHIFL |
| 11020_chromosome | silA | *Phytobacter diazotrophicus* | Pd-PT1 | | EMLPKC_02033 | BAC0341\|silA\|sp\|Q9ZHC9\|SILA_SALTM | 99.332 | 1048 | 7 | 0 | 1 | 1048 | 1 | 1048 | 0 | 2106 | 100 | BAC0341\|silA\|sp\|Q9ZHC9\|SILA_SALTM |
| 11020_chromosome | silB | *Phytobacter diazotrophicus* | Pd-PT1 | | EMLPKC_02032 | BAC0342\|silB\|sp\|Q9ZHD0\|SILB_SALTM | 96.279 | 430 | 16 | 0 | 1 | 430 | 1 | 430 | 0 | 858 | 100 | BAC0342\|silB\|sp\|Q9ZHD0\|SILB_SALTM |
| 11020_chromosome | silC | *Phytobacter diazotrophicus* | Pd-PT1 | | EMLPKC_02030 | BAC0343\|silC\|sp\|Q9ZHD2\|SILC_SALTM | 96.746 | 461 | 15 | 0 | 1 | 461 | 1 | 461 | 0 | 908 | 100 | BAC0343\|silC\|sp\|Q9ZHD2\|SILC_SALTM |
| 11020_chromosome | silE | *Phytobacter diazotrophicus* | Pd-PT1 | | EMLPKC_02027 | BAC0344\|silE\|sp\|Q9Z4N3\|SILE_SALTM | 80.42 | 143 | 28 | 0 | 1 | 143 | 1 | 143 | 1.19e-84 | 239 | 100 | BAC0344\|silE\|sp\|Q9Z4N3\|SILE_SALTM |
| 11020_chromosome | silF | *Phytobacter diazotrophicus* | Pd-PT1 | | EMLPKC_02031 | tr\|R4WBT7\|R4WBT7_KLEPN | 97.436 | 117 | 3 | 0 | 1 | 117 | 1 | 117 | 1.37e-82 | 232 | 100 | tr\|R4WBT7\|R4WBT7_KLEPN |
| 11020_chromosome | silP | *Phytobacter diazotrophicus* | Pd-PT1 | | EMLPKC_02035 | BAC0346\|silP\|sp\|Q9ZHC7\|SILP_SALTM | 98.157 | 814 | 14 | 1 | 1 | 813 | 11 | 824 | 0 | 1625 | 100 | BAC0346\|silP\|sp\|Q9ZHC7\|SILP_SALTM |
| 11020_chromosome | silR | *Phytobacter diazotrophicus* | Pd-PT1 | | EMLPKC_02029 | BAC0347\|silR\|sp\|Q9ZHD3\|SILR_SALTM | 92.982 | 228 | 14 | 2 | 1 | 226 | 1 | 228 | 1,07E-136 | 419 | 100 | BAC0347\|silR\|sp\|Q9ZHD3\|SILR_SALTM |
| 11020_chromosome | silS | *Phytobacter diazotrophicus* | Pd-PT1 | | EMLPKC_02028 | BAC0348\|silS\|sp\|Q9ZHD4\|SILS_SALTM | 92.713 | 494 | 32 | 3 | 1 | 490 | 1 | 494 | 0 | 922 | 99 | BAC0348\|silS\|sp\|Q9ZHD4\|SILS_SALTM |
| 11020_chromosome | smdA | *Phytobacter diazotrophicus* | Pd-PT1 | | EMLPKC_04473 | BAC0353\|smdA\|tr\|A7VN01\|A7VN01_SERMA | 81.261 | 587 | 110 | 0 | 1 | 587 | 1 | 587 | 0 | 951 | 100 | BAC0353\|smdA\|tr\|A7VN01\|A7VN01_SERMA |
| 11020_chromosome | sodA | *Phytobacter diazotrophicus* | Pd-PT1 | | EMLPKC_05586 | BAC0368\|sodA\|sp\|P00448\|SODM_ECOLI | 97.087 | 206 | 6 | 0 | 1 | 206 | 1 | 206 | 1,32E-136 | 417 | 100 | BAC0368\|sodA\|sp\|P00448\|SODM_ECOLI |
| 11020_chromosome | sodB | *Phytobacter diazotrophicus* | Pd-PT1 | | EMLPKC_02344 | BAC0707\|sodB\|sp\|P0AGD3\|SODF_ECOLI | 90.674 | 193 | 18 | 0 | 1 | 193 | 1 | 193 | 2,05E-117 | 367 | 100 | BAC0707\|sodB\|sp\|P0AGD3\|SODF_ECOLI |
| 11020_chromosome | soxR | *Phytobacter diazotrophicus* | Pd-PT1 | | EMLPKC_05298 | BAC0370\|soxR\|sp\|P0ACS2\|SOXR_ECOLI | 88.816 | 152 | 17 | 0 | 1 | 152 | 1 | 152 | 7,89E-86 | 281 | 100 | BAC0370\|soxR\|sp\|P0ACS2\|SOXR_ECOLI |
| 11020_chromosome | soxS | *Phytobacter diazotrophicus* | Pd-PT1 | | EMLPKC_05299 | BAC0371\|soxS\|sp\|P0A9E2\|SOXS_ECOLI | 90.476 | 105 | 10 | 0 | 1 | 105 | 1 | 105 | 3.8e-69 | 197 | 98 | BAC0371\|soxS\|sp\|P0A9E2\|SOXS_ECOLI |
| 11020_chromosome | sugE | *Phytobacter diazotrophicus* | Pd-PT1 | | EMLPKC_05185 | BAC0378\|sugE\|sp\|P69937\|SUGE_ECOLI | 87.5 | 104 | 13 | 0 | 1 | 104 | 1 | 104 | 3.32e-59 | 172 | 99 | BAC0378\|sugE\|sp\|P69937\|SUGE_ECOLI |
| 11020_chromosome | tolC | *Phytobacter diazotrophicus* | Pd-PT1 | | EMLPKC_00782 | BAC0393\|tolC\|sp\|P02930\|TOLC_ECOLI | 86.57 | 484 | 61 | 2 | 1 | 480 | 1 | 484 | 0 | 825 | 99 | BAC0393\|tolC\|sp\|P02930\|TOLC_ECOLI |
| 11020_chromosome | ychH | *Phytobacter diazotrophicus* | Pd-PT1 | | EMLPKC_03033 | BAC0434\|ychH\|sp\|P0AB49\|YCHH_ECOLI | 88.043 | 92 | 10 | 1 | 1 | 91 | 1 | 92 | 9,57E-32 | 140 | 100 | BAC0434\|ychH\|sp\|P0AB49\|YCHH_ECOLI |
| 11020_chromosome | yieF | *Phytobacter diazotrophicus* | Pd-PT1 | | EMLPKC_05691 | BAC0541\|yieF\|sp\|P0AGE6\|YIEF_ECOLI | 86.631 | 187 | 25 | 0 | 1 | 187 | 1 | 187 | 2.32e-122 | 338 | 99 | BAC0541\|yieF\|sp\|P0AGE6\|YIEF_ECOLI |
| 11020_chromosome | zntR/yhdM | *Phytobacter diazotrophicus* | Pd-PT1 | | EMLPKC_00492 | BAC0462\|zntR/yhdM\|sp\|P0ACS5\|ZNTR_ECO | 86.861 | 137 | 18 | 0 | 1 | 137 | 1 | 137 | 9.85e-90 | 252 | 99 | BAC0462\|zntR/yhdM\|sp\|P0ACS5\|ZNTR_ECO |
| 11020_chromosome | znuB/yebI | *Phytobacter diazotrophicus* | Pd-PT1 | | EMLPKC_03396 | BAC0464\|znuB/yebI\|sp\|P39832\|ZNUB_ECOL | 93.103 | 261 | 18 | 0 | 1 | 261 | 1 | 261 | 2,35E-158 | 476 | 100 | BAC0464\|znuB/yebI\|sp\|P39832\|ZNUB_ECOLI |
| 11020_chromosome | znuC/yebM | *Phytobacter diazotrophicus* | Pd-PT1 | | EMLPKC_03395 | BAC0465\|znuC/yebM\|sp\|P0A9X1\|ZNUC_EC | 88 | 250 | 30 | 0 | 1 | 250 | 1 | 250 | 2,53E-148 | 450 | 99 | BAC0465\|znuC/yebM\|sp\|P0A9X1\|ZNUC_ECO |
| 11020_chromosome | zraR/hydH | *Phytobacter diazotrophicus* | Pd-PT1 | | EMLPKC_05377 | BAC0467\|zraR/hydH\|sp\|P14375\|ZRAR_ECO | 83.296 | 443 | 72 | 1 | 1 | 443 | 1 | 441 | 0 | 745 | 100 | BAC0467\|zraR/hydH\|sp\|P14375\|ZRAR_ECOL |
| 11020_chromosome | zupT/ygiE | *Phytobacter diazotrophicus* | Pd-PT1 | | EMLPKC_00778 | BAC0469\|zupT/ygiE\|sp\|P0A8H3\|ZUPT_ECO | 88.803 | 259 | 27 | 1 | 1 | 259 | 1 | 257 | 9,00E-142 | 431 | 100 | BAC0469\|zupT/ygiE\|sp\|P0A8H3\|ZUPT_ECOL |
| 11020_chromosome | zur/yjbK | *Phytobacter diazotrophicus* | Pd-PT1 | | EMLPKC_05319 | BAC0470\|zur/yjbK\|sp\|P0AC51\|ZUR_ECOLI | 88.304 | 171 | 20 | 0 | 1 | 171 | 1 | 171 | 2.17e-114 | 317 | 100 | BAC0470\|zur/yjbK\|sp\|P0AC51\|ZUR_ECOLI |
| 11020_plasmid_1 | merA | *Phytobacter diazotrophicus* | Pd-PT1 | 1 | ECFHFM_0034 | sp\|P94702\|MERA_ENTAG | 99.465 | 561 | 3 | 0 | 1 | 561 | 1 | 561 | 0 | 1131 | 100 | sp\|P94702\|MERA_ENTAG |
| 11020_plasmid_1 | merC | *Phytobacter diazotrophicus* | Pd-PT1 | 1 | ECFHFM_0033 | BAC0664\|merC\|tr\|O66048\|O66048_PSEST | 80.142 | 141 | 28 | 0 | 1 | 141 | 1 | 141 | 2,01E-63 | 226 | 100 | BAC0664\|merC\|tr\|O66048\|O66048_PSEST |

| | | | | | | | | | | | | | | | | | | |
|---|---|---|---|---|---|---|---|---|---|---|---|---|---|---|---|---|---|---|
| 11020_plasmid_1 | merD | *Phytobacter diazotrophicus* | Pd-PT1 | 1 | ECFHFM_0035 | sp\|P0A2Q7\|MERD_ENTAG | 100 | 121 | 0 | 0 | 1 | 121 | 1 | 121 | 1.72e-83 | 235 | 100 | sp\|P0A2Q7\|MERD_ENTAG |
| 11020_plasmid_1 | merE | *Phytobacter diazotrophicus* | Pd-PT1 | 1 | ECFHFM_0036 | BAC0672\|merE\|tr\|Q79BE4\|Q79BE4_PSEST | 96.154 | 78 | 3 | 0 | 1 | 78 | 1 | 78 | 2,00E-51 | 150 | 100 | BAC0672\|merE\|tr\|Q79BE4\|Q79BE4_PSEST |
| 11020_plasmid_1 | merP | *Phytobacter diazotrophicus* | Pd-PT1 | 1 | ECFHFM_0032 | sp\|P0A218\|MERP_ENTCL | 100 | 91 | 0 | 0 | 1 | 91 | 1 | 91 | 9,90E-49 | 182 | 100 | sp\|P0A218\|MERP_ENTCL |
| 11020_plasmid_1 | merR | *Phytobacter diazotrophicus* | Pd-PT1 | 1 | ECFHFM_0030 | BAC0689\|merR\|tr\|Q934S8\|Q934S8_THIFE | 88.742 | 151 | 17 | 0 | 1 | 151 | 1 | 151 | 1.76e-98 | 275 | 100 | BAC0689\|merR\|tr\|Q934S8\|Q934S8_THIFE |
| 11020_plasmid_1 | merT | *Phytobacter diazotrophicus* | Pd-PT1 | 1 | ECFHFM_0031 | sp\|P94700\|MERT_ENTAG | 100 | 120 | 0 | 0 | 2 | 121 | 7 | 126 | 2.75e-84 | 237 | 99 | sp\|P94700\|MERT_ENTAG |
| 11020_plasmid_1 | qacEdelta1 | *Phytobacter diazotrophicus* | Pd-PT1 | 1 | ECFHFM_0061 | BAC0323\|qacEdelta1\|tr\|Q7BQY4\|Q7BQY4_P | 100 | 115 | 0 | 0 | 1 | 115 | 1 | 115 | 2,07E-61 | 219 | 100 | BAC0323\|qacEdelta1\|tr\|Q7BQY4\|Q7BQY4_PS |
| 1166_chromosome | acrA | *Phytobacter diazotrophicus* | Pd-PT1 | | EDLNFE_05579 | BAC0005\|acrA\|sp\|P0AE06\|ACRA_ECOLI | 84.171 | 398 | 62 | 1 | 1 | 398 | 1 | 397 | 0 | 642 | 100 | BAC0005\|acrA\|sp\|P0AE06\|ACRA_ECOLI |
| 1166_chromosome | acrB | *Phytobacter diazotrophicus* | Pd-PT1 | | EDLNFE_05578 | BAC0006\|acrB\|sp\|P31224\|ACRB_ECOLI | 89.228 | 1049 | 113 | 0 | 1 | 1049 | 1 | 1049 | 0 | 1907 | 100 | BAC0006\|acrB\|sp\|P31224\|ACRB_ECOLI |
| 1166_chromosome | acrD | *Phytobacter diazotrophicus* | Pd-PT1 | | EDLNFE_02865 | BAC0563\|acrD\|tr\|Q8ZN77\|Q8ZN77_SALTY | 90.725 | 1035 | 96 | 0 | 1 | 1035 | 1 | 1035 | 0 | 1945 | 99 | BAC0563\|acrD\|tr\|Q8ZN77\|Q8ZN77_SALTY |
| 1166_chromosome | actP/yjcG | *Phytobacter diazotrophicus* | Pd-PT1 | | EDLNFE_04722 | BAC0564\|actP/yjcG\|sp\|P32705\|ACTP_ECOL | 90.71 | 549 | 51 | 0 | 1 | 549 | 1 | 549 | 0 | 1009 | 100 | BAC0564\|actP/yjcG\|sp\|P32705\|ACTP_ECOLI |
| 1166_chromosome | arsB | *Phytobacter diazotrophicus* | Pd-PT1 | | EDLNFE_01273 | BAC0577\|arsB\|sp\|P74985\|ARSB_YEREN | 90.443 | 429 | 41 | 0 | 1 | 429 | 1 | 429 | 0 | 769 | 100 | BAC0577\|arsB\|sp\|P74985\|ARSB_YEREN |
| 1166_chromosome | arsC | *Phytobacter diazotrophicus* | Pd-PT1 | | EDLNFE_01272 | BAC0584\|arsC\|sp\|O50595\|ARSC_ACIMA | 83.688 | 141 | 23 | 0 | 1 | 141 | 1 | 141 | 3,01E-75 | 256 | 100 | BAC0584\|arsC\|sp\|O50595\|ARSC_ACIMA |
| 1166_chromosome | arsC | *Phytobacter diazotrophicus* | Pd-PT1 | | EDLNFE_01802 | BAC0584\|arsC\|sp\|O50595\|ARSC_ACIMA | 92.199 | 141 | 11 | 0 | 1 | 141 | 1 | 141 | 3,26E-80 | 269 | 100 | BAC0584\|arsC\|sp\|O50595\|ARSC_ACIMA |
| 1166_chromosome | arsH | *Phytobacter diazotrophicus* | Pd-PT1 | | EDLNFE_01275 | BAC0034\|arsH\|tr\|E8PS81\|E8PS81_YERPE | 92.241 | 232 | 18 | 0 | 1 | 232 | 1 | 232 | 7,10E-150 | 450 | 100 | BAC0034\|arsH\|tr\|E8PS81\|E8PS81_YERPE |
| 1166_chromosome | arsR | *Phytobacter diazotrophicus* | Pd-PT1 | | EDLNFE_01274 | BAC0588\|arsR\|tr\|P74986\|P74986_YEREN | 82.178 | 101 | 17 | 1 | 1 | 100 | 1 | 101 | 9.43e-59 | 172 | 94 | BAC0588\|arsR\|tr\|P74986\|P74986_YEREN |
| 1166_chromosome | baeR | *Phytobacter diazotrophicus* | Pd-PT1 | | EDLNFE_02526 | BAC0039\|baeR\|sp\|P69228\|BAER_ECOLI | 93.75 | 240 | 15 | 0 | 1 | 240 | 1 | 240 | 7,63E-154 | 461 | 100 | BAC0039\|baeR\|sp\|P69228\|BAER_ECOLI |
| 1166_chromosome | bcr | *Phytobacter diazotrophicus* | Pd-PT1 | | EDLNFE_02634 | BAC0041\|bcr\|sp\|P28246\|BCR_ECOLI | 85.859 | 396 | 56 | 0 | 1 | 396 | 1 | 396 | 0 | 662 | 99 | BAC0041\|bcr\|sp\|P28246\|BCR_ECOLI |
| 1166_chromosome | bhsA/ycfR/com | *Phytobacter diazotrophicus* | Pd-PT1 | | EDLNFE_02150 | BAC0049\|bhsA/ycfR/comC\|sp\|P0AB40\|BHSA | 81.176 | 85 | 16 | 0 | 1 | 85 | 1 | 85 | 2,21E-31 | 141 | 100 | BAC0049\|bhsA/ycfR/comC\|sp\|P0AB40\|BHSA_ |
| 1166_chromosome | copA | *Phytobacter diazotrophicus* | Pd-PT1 | | EDLNFE_05601 | BAC0725\|copA\|sp\|Q59385\|COPA_ECOLI | 85.252 | 834 | 122 | 1 | 1 | 833 | 1 | 834 | 0 | 1394 | 100 | BAC0725\|copA\|sp\|Q59385\|COPA_ECOLI |
| 1166_chromosome | corA | *Phytobacter diazotrophicus* | Pd-PT1 | | EDLNFE_04549 | BAC0641\|corA\|sp\|P0A2R8\|CORA_SALTY | 95.253 | 316 | 15 | 0 | 1 | 316 | 1 | 316 | 0 | 616 | 100 | BAC0641\|corA\|sp\|P0A2R8\|CORA_SALTY |
| 1166_chromosome | corC | *Phytobacter diazotrophicus* | Pd-PT1 | | EDLNFE_00325 | BAC0088\|corC\|sp\|P0A2L3\|CORC_SALTY | 93.836 | 292 | 17 | 1 | 1 | 291 | 1 | 292 | 0 | 529 | 100 | BAC0088\|corC\|sp\|P0A2L3\|CORC_SALTY |
| 1166_chromosome | corD | *Phytobacter diazotrophicus* | Pd-PT1 | | EDLNFE_05155 | BAC0644\|corD\|sp\|Q56017\|APAG_SALTY | 84.8 | 125 | 19 | 0 | 1 | 125 | 1 | 125 | 2.34e-77 | 220 | 100 | BAC0644\|corD\|sp\|Q56017\|APAG_SALTY |
| 1166_chromosome | cpxA | *Phytobacter diazotrophicus* | Pd-PT1 | | EDLNFE_04429 | BAC0532\|cpxA\|tr\|C4WZK5\|C4WZK5_KLEPN | 94.53 | 457 | 25 | 0 | 1 | 457 | 1 | 457 | 0 | 822 | 100 | BAC0532\|cpxA\|tr\|C4WZK5\|C4WZK5_KLEPN |
| 1166_chromosome | cpxR | *Phytobacter diazotrophicus* | Pd-PT1 | | EDLNFE_04430 | BAC0533\|cpxR\|tr\|C4WZK6\|C4WZK6_KLEPN | 96.121 | 232 | 9 | 0 | 1 | 232 | 1 | 232 | 4.62e-155 | 425 | 100 | BAC0533\|cpxR\|tr\|C4WZK6\|C4WZK6_KLEPN |
| 1166_chromosome | cueR/ybbI | *Phytobacter diazotrophicus* | Pd-PT1 | | EDLNFE_05643 | BAC0105\|cueR/ybbI\|sp\|P0A9G4\|CUER_ECO | 84.328 | 134 | 21 | 0 | 1 | 134 | 1 | 134 | 2.71e-86 | 243 | 97 | BAC0105\|cueR/ybbI\|sp\|P0A9G4\|CUER_ECOL |
| 1166_chromosome | cutA | *Phytobacter diazotrophicus* | Pd-PT1 | | EDLNFE_04810 | BAC0113\|cutA\|sp\|P69488\|CUTA_ECOLI | 80.392 | 102 | 20 | 0 | 6 | 107 | 11 | 112 | 8.94e-61 | 177 | 95 | BAC0113\|cutA\|sp\|P69488\|CUTA_ECOLI |
| 1166_chromosome | cutE/lnt | *Phytobacter diazotrophicus* | Pd-PT1 | | EDLNFE_00324 | BAC0115\|cutE/lnt\|sp\|P23930\|LNT_ECOLI | 83.398 | 512 | 85 | 0 | 1 | 512 | 1 | 512 | 0 | 882 | 100 | BAC0115\|cutE/lnt\|sp\|P23930\|LNT_ECOLI |
| 1166_chromosome | dsbA | *Phytobacter diazotrophicus* | Pd-PT1 | | EDLNFE_04369 | BAC0136\|dsbA\|sp\|P0AEG4\|DSBA_ECOLI | 80.769 | 208 | 39 | 1 | 1 | 207 | 1 | 208 | 3,51E-114 | 360 | 100 | BAC0136\|dsbA\|sp\|P0AEG4\|DSBA_ECOLI |
| 1166_chromosome | dsbB | *Phytobacter diazotrophicus* | Pd-PT1 | | EDLNFE_00989 | BAC0137\|dsbB\|sp\|P0A6M2\|DSBB_ECOLI | 82.955 | 176 | 30 | 0 | 1 | 176 | 1 | 176 | 1.18e-112 | 313 | 100 | BAC0137\|dsbB\|sp\|P0A6M2\|DSBB_ECOLI |
| 1166_chromosome | dsbC | *Phytobacter diazotrophicus* | Pd-PT1 | | EDLNFE_03369 | BAC0138\|dsbC\|sp\|P0AEG6\|DSBC_ECOLI | 82.278 | 237 | 41 | 1 | 1 | 237 | 1 | 236 | 5,42E-135 | 412 | 100 | BAC0138\|dsbC\|sp\|P0AEG6\|DSBC_ECOLI |
| 1166_chromosome | emmdR | *Phytobacter diazotrophicus* | Pd-PT1 | | EDLNFE_02399 | BAC0146\|emmdR\|tr\|D5CJ69\|D5CJ69_ENTC | 89.542 | 459 | 48 | 0 | 1 | 459 | 1 | 459 | 0 | 825 | 99 | BAC0146\|emmdR\|tr\|D5CJ69\|D5CJ69_ENTCC |
| 1166_chromosome | emrA | *Phytobacter diazotrophicus* | Pd-PT1 | | EDLNFE_03099 | BAC0147\|emrA\|sp\|P27303\|EMRA_ECOLI | 83.077 | 390 | 66 | 0 | 1 | 390 | 1 | 390 | 0 | 659 | 100 | BAC0147\|emrA\|sp\|P27303\|EMRA_ECOLI |
| 1166_chromosome | emrB | *Phytobacter diazotrophicus* | Pd-PT1 | | EDLNFE_03100 | BAC0148\|emrB\|sp\|P0AEJ0\|EMRB_ECOLI | 94.024 | 502 | 30 | 0 | 1 | 502 | 1 | 502 | 0 | 939 | 98 | BAC0148\|emrB\|sp\|P0AEJ0\|EMRB_ECOLI |
| 1166_chromosome | emrD | *Phytobacter diazotrophicus* | Pd-PT1 | | EDLNFE_04288 | BAC0149\|emrD\|sp\|P31442\|EMRD_ECOLI | 82.308 | 390 | 69 | 0 | 1 | 390 | 1 | 390 | 0 | 566 | 94 | BAC0149\|emrD\|sp\|P31442\|EMRD_ECOLI |
| 1166_chromosome | emrR | *Phytobacter diazotrophicus* | Pd-PT1 | | EDLNFE_03098 | BAC0559\|emrR\|sp\|P0ACR9\|MPRA_ECOLI | 91.429 | 175 | 15 | 0 | 1 | 175 | 1 | 175 | 1,52E-105 | 335 | 99 | BAC0559\|emrR\|sp\|P0ACR9\|MPRA_ECOLI |
| 1166_chromosome | fabI | *Phytobacter diazotrophicus* | Pd-PT1 | | EDLNFE_01701 | BAC0156\|fabI\|sp\|P0AEK4\|FABI_ECOLI | 93.893 | 262 | 16 | 0 | 1 | 262 | 1 | 262 | 0 | 510 | 100 | BAC0156\|fabI\|sp\|P0AEK4\|FABI_ECOLI |
| 1166_chromosome | fieF/yiip | *Phytobacter diazotrophicus* | Pd-PT1 | | EDLNFE_04432 | BAC0167\|fieF/yiip\|sp\|P69380\|FIEF_ECOLI | 88.356 | 292 | 34 | 0 | 1 | 292 | 1 | 292 | 0 | 516 | 99 | BAC0167\|fieF/yiip\|sp\|P69380\|FIEF_ECOLI |
| 1166_chromosome | glpF | *Phytobacter diazotrophicus* | Pd-PT1 | | EDLNFE_04445 | BAC0181\|glpF\|sp\|P0AER0\|GLPF_ECOLI | 89.362 | 282 | 29 | 1 | 1 | 282 | 1 | 281 | 0 | 515 | 100 | BAC0181\|glpF\|sp\|P0AER0\|GLPF_ECOLI |
| 1166_chromosome | ibpA | *Phytobacter diazotrophicus* | Pd-PT1 | | EDLNFE_04298 | BAC0194\|ibpA\|sp\|P0C054\|IBPA_ECOLI | 94.161 | 137 | 8 | 0 | 1 | 137 | 1 | 137 | 9,34E-80 | 265 | 100 | BAC0194\|ibpA\|sp\|P0C054\|IBPA_ECOLI |
| 1166_chromosome | ibpB | *Phytobacter diazotrophicus* | Pd-PT1 | | EDLNFE_04297 | BAC0195\|ibpB\|sp\|P0C058\|IBPB_ECOLI | 80.986 | 142 | 27 | 0 | 1 | 142 | 1 | 142 | 2,54E-70 | 244 | 100 | BAC0195\|ibpB\|sp\|P0C058\|IBPB_ECOLI |
| 1166_chromosome | iclR | *Phytobacter diazotrophicus* | Pd-PT1 | | EDLNFE_04650 | BAC0196\|iclR\|sp\|P16528\|ICLR_ECOLI | 87.591 | 274 | 34 | 0 | 1 | 274 | 1 | 274 | 0 | 497 | 99 | BAC0196\|iclR\|sp\|P16528\|ICLR_ECOLI |
| 1166_chromosome | kexD | *Phytobacter diazotrophicus* | Pd-PT1 | | EDLNFE_01881 | BAC0492\|kexD\|tr\|A6TA71\|A6TA71_KLEP7 | 85.921 | 1037 | 146 | 0 | 1 | 1037 | 1 | 1037 | 0 | 1835 | 99 | BAC0492\|kexD\|tr\|A6TA71\|A6TA71_KLEP7 |
| 1166_chromosome | kpnE | *Phytobacter diazotrophicus* | Pd-PT1 | | EDLNFE_01782 | BAC0476\|kpnE\|tr\|C4X7Z3\|C4X7Z3_KLEPN | 81.667 | 120 | 22 | 0 | 1 | 120 | 1 | 120 | 1.63e-65 | 189 | 100 | BAC0476\|kpnE\|tr\|C4X7Z3\|C4X7Z3_KLEPN |
| 1166_chromosome | kpnF | *Phytobacter diazotrophicus* | Pd-PT1 | | EDLNFE_01781 | BAC0477\|kpnF\|tr\|C4X7Z4\|C4X7Z4_KLEPN | 83.486 | 109 | 18 | 0 | 1 | 109 | 1 | 109 | 6.4e-63 | 182 | 100 | BAC0477\|kpnF\|tr\|C4X7Z4\|C4X7Z4_KLEPN |
| 1166_chromosome | kpnO | *Phytobacter diazotrophicus* | Pd-PT1 | | EDLNFE_02653 | BAC0529\|kpnO\|tr\|C4XBC3\|C4XBC3_KLEPN | 82.4 | 375 | 54 | 3 | 1 | 373 | 1 | 365 | 0 | 606 | 100 | BAC0529\|kpnO\|tr\|C4XBC3\|C4XBC3_KLEPN |
| 1166_chromosome | marA | *Phytobacter diazotrophicus* | Pd-PT1 | | EDLNFE_01386 | BAC0560\|marA\|sp\|P0ACH5\|MARA_ECOLI | 92.126 | 127 | 10 | 0 | 1 | 127 | 1 | 127 | 2,63E-71 | 245 | 100 | BAC0560\|marA\|sp\|P0ACH5\|MARA_ECOLI |
| 1166_chromosome | marR | *Phytobacter diazotrophicus* | Pd-PT1 | | EDLNFE_01387 | BAC0561\|marR\|sp\|P27245\|MARR_ECOLI | 86.806 | 144 | 19 | 0 | 11 | 154 | 1 | 144 | 8.17e-94 | 263 | 94 | BAC0561\|marR\|sp\|P27245\|MARR_ECOLI |
| 1166_chromosome | mdfA/cmr | *Phytobacter diazotrophicus* | Pd-PT1 | | EDLNFE_00525 | BAC0208\|mdfA/cmr\|sp\|P0AEY8\|MDFA_ECO | 87.286 | 409 | 52 | 0 | 1 | 409 | 1 | 409 | 0 | 716 | 99 | BAC0208\|mdfA/cmr\|sp\|P0AEY8\|MDFA_ECOL |
| 1166_chromosome | mdtB/yegN | *Phytobacter diazotrophicus* | Pd-PT1 | | EDLNFE_02522 | BAC0211\|mdtB/yegN\|sp\|P76398\|MDTB_ECO | 90.192 | 1040 | 102 | 0 | 1 | 1040 | 1 | 1040 | 0 | 1837 | 100 | BAC0211\|mdtB/yegN\|sp\|P76398\|MDTB_ECOL |
| 1166_chromosome | mdtC/yegO | *Phytobacter diazotrophicus* | Pd-PT1 | | EDLNFE_02523 | BAC0212\|mdtC/yegO\|sp\|P76399\|MDTC_ECO | 89.561 | 1025 | 107 | 0 | 1 | 1025 | 1 | 1025 | 0 | 1819 | 100 | BAC0212\|mdtC/yegO\|sp\|P76399\|MDTC_ECO |
| 1166_chromosome | mdtG/yceE | *Phytobacter diazotrophicus* | Pd-PT1 | | EDLNFE_02213 | BAC0215\|mdtG/yceE\|sp\|P25744\|MDTG_ECO | 83.168 | 404 | 68 | 0 | 2 | 405 | 5 | 408 | 0 | 660 | 99 | BAC0215\|mdtG/yceE\|sp\|P25744\|MDTG_ECO |
| 1166_chromosome | mdtK/ydhE | *Phytobacter diazotrophicus* | Pd-PT1 | | EDLNFE_01985 | BAC0218\|mdtK/ydhE\|sp\|P37340\|MDTK_ECO | 89.278 | 457 | 49 | 0 | 1 | 457 | 1 | 457 | 0 | 814 | 100 | BAC0218\|mdtK/ydhE\|sp\|P37340\|MDTK_ECOL |
| 1166_chromosome | mgtA | *Phytobacter diazotrophicus* | Pd-PT1 | | EDLNFE_04938 | BAC0087\|mgtA\|sp\|P0ABB8\|ATMA_ECOLI | 85.128 | 901 | 131 | 1 | 1 | 901 | 1 | 898 | 0 | 1600 | 100 | BAC0087\|mgtA\|sp\|P0ABB8\|ATMA_ECOLI |
| 1166_chromosome | mntH/yfeP | *Phytobacter diazotrophicus* | Pd-PT1 | | EDLNFE_02824 | BAC0251\|mntH/yfeP\|sp\|P0A769\|MNTH_ECO | 90.291 | 412 | 40 | 0 | 1 | 412 | 1 | 412 | 0 | 731 | 100 | BAC0251\|mntH/yfeP\|sp\|P0A769\|MNTH_ECOL |
| 1166_chromosome | mntP/yebN | *Phytobacter diazotrophicus* | Pd-PT1 | | EDLNFE_00962 | BAC0252\|mntP/yebN\|sp\|P76264\|MNTP_ECO | 82.796 | 186 | 32 | 0 | 1 | 186 | 1 | 186 | 2.72e-113 | 316 | 99 | BAC0252\|mntP/yebN\|sp\|P76264\|MNTP_ECO |
| 1166_chromosome | mntR | *Phytobacter diazotrophicus* | Pd-PT1 | | EDLNFE_00467 | BAC0253\|mntR\|sp\|P0A9F1\|MNTR_ECOLI | 89.542 | 153 | 15 | 1 | 1 | 152 | 1 | 153 | 6,73E-81 | 269 | 97 | BAC0253\|mntR\|sp\|P0A9F1\|MNTR_ECOLI |
| 1166_chromosome | modA | *Phytobacter diazotrophicus* | Pd-PT1 | | EDLNFE_00409 | BAC0609\|modA\|sp\|P37329\|MODA_ECOLI | 83.529 | 255 | 42 | 0 | 1 | 255 | 1 | 255 | 6.3e-160 | 439 | 99 | BAC0609\|modA\|sp\|P37329\|MODA_ECOLI |
| 1166_chromosome | modB | *Phytobacter diazotrophicus* | Pd-PT1 | | EDLNFE_00410 | BAC0610\|modB\|sp\|P0AF01\|MODB_ECOLI | 91.703 | 229 | 19 | 0 | 1 | 229 | 1 | 229 | 1.23e-140 | 388 | 100 | BAC0610\|modB\|sp\|P0AF01\|MODB_ECOLI |
| 1166_chromosome | modC | *Phytobacter diazotrophicus* | Pd-PT1 | | EDLNFE_00411 | BAC0611\|modC\|sp\|P09833\|MODC_ECOLI | 85.795 | 352 | 50 | 0 | 1 | 352 | 1 | 352 | 0 | 583 | 100 | BAC0611\|modC\|sp\|P09833\|MODC_ECOLI |
| 1166_chromosome | modE | *Phytobacter diazotrophicus* | Pd-PT1 | | EDLNFE_00406 | BAC0608\|modE\|sp\|P0A9G8\|MODE_ECOLI | 82.061 | 262 | 47 | 0 | 1 | 262 | 1 | 262 | 1.69e-141 | 393 | 100 | BAC0608\|modE\|sp\|P0A9G8\|MODE_ECOLI |
| 1166_chromosome | nfsA | *Phytobacter diazotrophicus* | Pd-PT1 | | EDLNFE_00541 | BAC0540\|nfsA\|sp\|P17117\|NFSA_ECOLI | 81.667 | 240 | 44 | 0 | 1 | 240 | 1 | 240 | 3,13E-128 | 398 | 100 | BAC0540\|nfsA\|sp\|P17117\|NFSA_ECOLI |
| 1166_chromosome | nikA | *Phytobacter diazotrophicus* | Pd-PT1 | | EDLNFE_04000 | BAC0270\|nikA\|sp\|P33590\|NIKA_ECOLI | 80.88 | 523 | 100 | 0 | 1 | 523 | 2 | 524 | 0 | 899 | 100 | BAC0270\|nikA\|sp\|P33590\|NIKA_ECOLI |
| 1166_chromosome | nikB | *Phytobacter diazotrophicus* | Pd-PT1 | | EDLNFE_04001 | BAC0271\|nikB\|sp\|P33591\|NIKB_ECOLI | 84.076 | 314 | 50 | 0 | 1 | 314 | 1 | 314 | 0 | 548 | 100 | BAC0271\|nikB\|sp\|P33591\|NIKB_ECOLI |
| 1166_chromosome | nikC | *Phytobacter diazotrophicus* | Pd-PT1 | | EDLNFE_04002 | BAC0272\|nikC\|sp\|P0AFA9\|NIKC_ECOLI | 84.477 | 277 | 43 | 0 | 1 | 277 | 1 | 277 | 5.59e-163 | 449 | 100 | BAC0272\|nikC\|sp\|P0AFA9\|NIKC_ECOLI |
| 1166_chromosome | nikR | *Phytobacter diazotrophicus* | Pd-PT1 | | EDLNFE_04005 | BAC0275\|nikR\|sp\|P0A6Z6\|NIKR_ECOLI | 81.818 | 132 | 24 | 0 | 1 | 132 | 1 | 132 | 2.55e-68 | 198 | 89 | BAC0275\|nikR\|sp\|P0A6Z6\|NIKR_ECOLI |
| 1166_chromosome | oqxA | *Phytobacter diazotrophicus* | Pd-PT1 | | EDLNFE_01098 | BAC0294\|oqxA\|tr\|Q69HW3\|Q69HW3_ECOLX | 90.537 | 391 | 37 | 0 | 1 | 391 | 1 | 391 | 0 | 684 | 100 | BAC0294\|oqxA\|tr\|Q69HW3\|Q69HW3_ECOLX |
| 1166_chromosome | oqxB | *Phytobacter diazotrophicus* | Pd-PT1 | | EDLNFE_01097 | BAC0295\|oqxB\|tr\|Q69HW2\|Q69HW2_ECOLX | 96.952 | 1050 | 32 | 0 | 1 | 1050 | 1 | 1050 | 0 | 2056 | 100 | BAC0295\|oqxB\|tr\|Q69HW2\|Q69HW2_ECOLX |
| 1166_chromosome | ostA/lptD | *Phytobacter diazotrophicus* | Pd-PT1 | | EDLNFE_05159 | BAC0296\|ostA/lptD\|sp\|P31554\|LPTD_ECOLI | 82.398 | 784 | 134 | 3 | 9 | 788 | 1 | 784 | 0 | 1366 | 99 | BAC0296\|ostA/lptD\|sp\|P31554\|LPTD_ECOLI |
| 1166_chromosome | oxyRkp | *Phytobacter diazotrophicus* | Pd-PT1 | | EDLNFE_04481 | BAC0536\|oxyRkp\|tr\|C4WZN6\|C4WZN6_KLE | 97.705 | 305 | 7 | 0 | 1 | 305 | 1 | 305 | 0 | 611 | 100 | BAC0536\|oxyRkp\|tr\|C4WZN6\|C4WZN6_KLEP |
| 1166_chromosome | pcoA | *Phytobacter diazotrophicus* | Pd-PT1 | | EDLNFE_02278 | BAC0303\|pcoA\|sp\|Q47452\|PCOA_ECOLX | 100 | 605 | 0 | 0 | 1 | 605 | 1 | 605 | 0 | 1255 | 100 | BAC0303\|pcoA\|sp\|Q47452\|PCOA_ECOLX |
| 1166_chromosome | pcoB | *Phytobacter diazotrophicus* | Pd-PT1 | | EDLNFE_02277 | BAC0304\|pcoB\|sp\|Q47453\|PCOB_ECOLX | 100 | 296 | 0 | 0 | 3 | 298 | 1 | 296 | 0 | 609 | 99 | BAC0304\|pcoB\|sp\|Q47453\|PCOB_ECOLX |
| 1166_chromosome | pcoC | *Phytobacter diazotrophicus* | Pd-PT1 | | EDLNFE_02276 | BAC0305\|pcoC\|sp\|Q47454\|PCOC_ECOLX | 100 | 126 | 0 | 0 | 1 | 126 | 1 | 126 | 1,04E-75 | 256 | 100 | BAC0305\|pcoC\|sp\|Q47454\|PCOC_ECOLX |
| 1166_chromosome | pcoD | *Phytobacter diazotrophicus* | Pd-PT1 | | EDLNFE_02275 | BAC0306\|pcoD\|sp\|Q47455\|PCOD_ECOLX | 99.676 | 309 | 1 | 0 | 1 | 309 | 1 | 309 | 0 | 611 | 100 | BAC0306\|pcoD\|sp\|Q47455\|PCOD_ECOLX |
| 1166_chromosome | pcoE | *Phytobacter diazotrophicus* | Pd-PT1 | | EDLNFE_02272 | BAC0307\|pcoE\|sp\|Q47459\|PCOE_ECOLX | 90.972 | 144 | 13 | 0 | 1 | 144 | 1 | 144 | 1.94e-83 | 237 | 100 | BAC0307\|pcoE\|sp\|Q47459\|PCOE_ECOLX |
| 1166_chromosome | pcoR | *Phytobacter diazotrophicus* | Pd-PT1 | | EDLNFE_02274 | BAC0308\|pcoR\|sp\|Q47456\|PCOR_ECOLX | 99.558 | 226 | 1 | 0 | 1 | 226 | 1 | 226 | 4.31e-167 | 455 | 100 | BAC0308\|pcoR\|sp\|Q47456\|PCOR_ECOLX |
| 1166_chromosome | pcoS | *Phytobacter diazotrophicus* | Pd-PT1 | | EDLNFE_02273 | BAC0309\|pcoS\|sp\|Q47457\|PCOS_ECOLX | 98.712 | 466 | 6 | 0 | 1 | 466 | 1 | 466 | 0 | 945 | 100 | BAC0309\|pcoS\|sp\|Q47457\|PCOS_ECOLX |
| 1166_chromosome | phoB | *Phytobacter diazotrophicus* | Pd-PT1 | | EDLNFE_02132 | BAC0530\|phoB\|tr\|C4X6T6\|C4X6T6_KLEPN | 90.991 | 222 | 20 | 0 | 1 | 222 | 15 | 236 | 3,26E-136 | 417 | 99 | BAC0530\|phoB\|tr\|C4X6T6\|C4X6T6_KLEPN |
| 1166_chromosome | phoR | *Phytobacter diazotrophicus* | Pd-PT1 | | EDLNFE_02133 | BAC0531\|phoR\|tr\|C4X6T5\|C4X6T5_KLEPN | 81.59 | 478 | 87 | 1 | 1 | 477 | 5 | 482 | 0 | 827 | 99 | BAC0531\|phoR\|tr\|C4X6T5\|C4X6T5_KLEPN |
| 1166_chromosome | pitA | *Phytobacter diazotrophicus* | Pd-PT1 | | EDLNFE_04052 | BAC0312\|pitA\|sp\|P0AFJ7\|PITA_ECOLI | 86.172 | 499 | 68 | 1 | 1 | 498 | 1 | 499 | 0 | 848 | 100 | BAC0312\|pitA\|sp\|P0AFJ7\|PITA_ECOLI |
| 1166_chromosome | pstA | *Phytobacter diazotrophicus* | Pd-PT1 | | EDLNFE_04328 | BAC0315\|pstA\|sp\|P07654\|PSTA_ECOLI | 91.525 | 295 | 25 | 0 | 1 | 295 | 1 | 295 | 0 | 544 | 100 | BAC0315\|pstA\|sp\|P07654\|PSTA_ECOLI |
| 1166_chromosome | pstB | *Phytobacter diazotrophicus* | Pd-PT1 | | EDLNFE_04327 | BAC0316\|pstB\|sp\|P0AAH0\|PSTB_ECOLI | 97.276 | 257 | 7 | 0 | 1 | 257 | 1 | 257 | 0 | 526 | 100 | BAC0316\|pstB\|sp\|P0AAH0\|PSTB_ECOLI |
| 1166_chromosome | pstC | *Phytobacter diazotrophicus* | Pd-PT1 | | EDLNFE_04329 | BAC0317\|pstC\|sp\|P0AGH8\|PSTC_ECOLI | 94.984 | 319 | 16 | 0 | 1 | 319 | 1 | 319 | 0 | 594 | 100 | BAC0317\|pstC\|sp\|P0AGH8\|PSTC_ECOLI |
| 1166_chromosome | pstS | *Phytobacter diazotrophicus* | Pd-PT1 | | EDLNFE_04330 | BAC0318\|pstS\|sp\|P0AG82\|PSTS_ECOLI | 87.861 | 346 | 42 | 0 | 1 | 346 | 1 | 346 | 0 | 602 | 100 | BAC0318\|pstS\|sp\|P0AG82\|PSTS_ECOLI |
| 1166_chromosome | rcnR/yohL | *Phytobacter diazotrophicus* | Pd-PT1 | | EDLNFE_02975 | BAC0332\|rcnR/yohL\|sp\|P64530\|RCNR_ECO | 87.778 | 90 | 11 | 0 | 1 | 90 | 1 | 90 | 2,23E-39 | 161 | 100 | BAC0332\|rcnR/yohL\|sp\|P64530\|RCNR_ECOL |
| 1166_chromosome | robA | *Phytobacter diazotrophicus* | Pd-PT1 | | EDLNFE_05083 | BAC0334\|robA\|sp\|P0ACI0\|ROB_ECOLI | 81.315 | 289 | 54 | 0 | 1 | 289 | 1 | 289 | 2,26E-164 | 494 | 100 | BAC0334\|robA\|sp\|P0ACI0\|ROB_ECOLI |
| 1166_chromosome | rpoS | *Phytobacter diazotrophicus* | Pd-PT1 | | EDLNFE_03195 | BAC0335\|rpoS\|sp\|P35540\|RPOS_SHIFL | 98.788 | 330 | 4 | 0 | 1 | 330 | 1 | 330 | 0 | 652 | 100 | BAC0335\|rpoS\|sp\|P35540\|RPOS_SHIFL |
| 1166_chromosome | silA | *Phytobacter diazotrophicus* | Pd-PT1 | | EDLNFE_02285 | BAC0341\|silA\|sp\|Q9ZHC9\|SILA_SALTM | 99.332 | 1048 | 7 | 0 | 1 | 1048 | 1 | 1048 | 0 | 2106 | 100 | BAC0341\|silA\|sp\|Q9ZHC9\|SILA_SALTM |
| 1166_chromosome | silB | *Phytobacter diazotrophicus* | Pd-PT1 | | EDLNFE_02286 | BAC0342\|silB\|sp\|Q9ZHD0\|SILB_SALTM | 96.279 | 430 | 16 | 0 | 1 | 430 | 1 | 430 | 0 | 858 | 100 | BAC0342\|silB\|sp\|Q9ZHD0\|SILB_SALTM |
| 1166_chromosome | silC | *Phytobacter diazotrophicus* | Pd-PT1 | | EDLNFE_02288 | BAC0343\|silC\|sp\|Q9ZHD2\|SILC_SALTM | 96.746 | 461 | 15 | 0 | 1 | 461 | 1 | 461 | 0 | 908 | 100 | BAC0343\|silC\|sp\|Q9ZHD2\|SILC_SALTM |
| 1166_chromosome | silE | *Phytobacter diazotrophicus* | Pd-PT1 | | EDLNFE_02291 | BAC0344\|silE\|sp\|Q9Z4N3\|SILE_SALTM | 80.42 | 143 | 28 | 0 | 1 | 143 | 1 | 143 | 1.19e-84 | 239 | 100 | BAC0344\|silE\|sp\|Q9Z4N3\|SILE_SALTM |
| 1166_chromosome | silF | *Phytobacter diazotrophicus* | Pd-PT1 | | EDLNFE_02287 | tr\|R4WBT7\|R4WBT7_KLEPN | 97.436 | 117 | 3 | 0 | 1 | 117 | 1 | 117 | 1.37e-82 | 232 | 100 | tr\|R4WBT7\|R4WBT7_KLEPN |

| | | | | | | | | | | | | | | | | | | |
|---|---|---|---|---|---|---|---|---|---|---|---|---|---|---|---|---|---|---|
| 1166_chromosome | silP | *Phytobacter diazotrophicus* | Pd-PT1 | | EDLNFE_02283 | BAC0346\|silP\|sp\|Q9ZHC7\|SILP_SALTM | 98.157 | 814 | 14 | 1 | 1 | 813 | 11 | 824 | 0 | 1625 | 100 | BAC0346\|silP\|sp\|Q9ZHC7\|SILP_SALTM |
| 1166_chromosome | silR | *Phytobacter diazotrophicus* | Pd-PT1 | | EDLNFE_02289 | BAC0347\|silR\|sp\|Q9ZHD3\|SILR_SALTM | 92.982 | 228 | 14 | 2 | 1 | 226 | 1 | 228 | 1,07E-136 | 419 | 100 | BAC0347\|silR\|sp\|Q9ZHD3\|SILR_SALTM |
| 1166_chromosome | silS | *Phytobacter diazotrophicus* | Pd-PT1 | | EDLNFE_02290 | BAC0348\|silS\|sp\|Q9ZHD4\|SILS_SALTM | 92.713 | 494 | 32 | 3 | 1 | 490 | 1 | 494 | 0 | 922 | 99 | BAC0348\|silS\|sp\|Q9ZHD4\|SILS_SALTM |
| 1166_chromosome | smdA | *Phytobacter diazotrophicus* | Pd-PT1 | | EDLNFE_05547 | BAC0353\|smdA\|tr\|A7VN01\|A7VN01_SERMA | 81.261 | 587 | 110 | 0 | 1 | 587 | 1 | 587 | 0 | 951 | 100 | BAC0353\|smdA\|tr\|A7VN01\|A7VN01_SERMA |
| 1166_chromosome | sodA | *Phytobacter diazotrophicus* | Pd-PT1 | | EDLNFE_04425 | BAC0368\|sodA\|sp\|P00448\|SODM_ECOLI | 97.087 | 206 | 6 | 0 | 1 | 206 | 1 | 206 | 1,32E-136 | 417 | 100 | BAC0368\|sodA\|sp\|P00448\|SODM_ECOLI |
| 1166_chromosome | sodB | *Phytobacter diazotrophicus* | Pd-PT1 | | EDLNFE_01974 | BAC0707\|sodB\|sp\|P0AGD3\|SODF_ECOLI | 90.674 | 193 | 18 | 0 | 1 | 193 | 1 | 193 | 2,05E-117 | 367 | 100 | BAC0707\|sodB\|sp\|P0AGD3\|SODF_ECOLI |
| 1166_chromosome | soxR | *Phytobacter diazotrophicus* | Pd-PT1 | | EDLNFE_04712 | BAC0370\|soxR\|sp\|P0ACS2\|SOXR_ECOLI | 88.816 | 152 | 17 | 0 | 1 | 152 | 1 | 152 | 7,89E-86 | 281 | 100 | BAC0370\|soxR\|sp\|P0ACS2\|SOXR_ECOLI |
| 1166_chromosome | soxS | *Phytobacter diazotrophicus* | Pd-PT1 | | EDLNFE_04711 | BAC0371\|soxS\|sp\|P0A9E2\|SOXS_ECOLI | 90.476 | 105 | 10 | 0 | 1 | 105 | 1 | 105 | 3.8e-69 | 197 | 98 | BAC0371\|soxS\|sp\|P0A9E2\|SOXS_ECOLI |
| 1166_chromosome | sugE | *Phytobacter diazotrophicus* | Pd-PT1 | | EDLNFE_04825 | BAC0378\|sugE\|sp\|P69937\|SUGE_ECOLI | 87.5 | 104 | 13 | 0 | 1 | 104 | 1 | 104 | 3.32e-59 | 172 | 99 | BAC0378\|sugE\|sp\|P69937\|SUGE_ECOLI |
| 1166_chromosome | tolC | *Phytobacter diazotrophicus* | Pd-PT1 | | EDLNFE_03540 | BAC0393\|tolC\|sp\|P02930\|TOLC_ECOLI | 86.57 | 484 | 61 | 2 | 1 | 480 | 1 | 484 | 0 | 825 | 99 | BAC0393\|tolC\|sp\|P02930\|TOLC_ECOLI |
| 1166_chromosome | ychH | *Phytobacter diazotrophicus* | Pd-PT1 | | EDLNFE_01279 | BAC0434\|ychH\|sp\|P0AB49\|YCHH_ECOLI | 88.043 | 92 | 10 | 1 | 1 | 91 | 1 | 92 | 9,57E-32 | 140 | 100 | BAC0434\|ychH\|sp\|P0AB49\|YCHH_ECOLI |
| 1166_chromosome | yieF | *Phytobacter diazotrophicus* | Pd-PT1 | | EDLNFE_04320 | BAC0541\|yieF\|sp\|P0AGE6\|YIEF_ECOLI | 86.631 | 187 | 25 | 0 | 1 | 187 | 1 | 187 | 2.32e-122 | 338 | 99 | BAC0541\|yieF\|sp\|P0AGE6\|YIEF_ECOLI |
| 1166_chromosome | zntR/yhdM | *Phytobacter diazotrophicus* | Pd-PT1 | | EDLNFE_03829 | BAC0462\|zntR/yhdM\|sp\|P0ACS5\|ZNTR_ECO | 86.861 | 137 | 18 | 0 | 1 | 137 | 1 | 137 | 9.85e-90 | 252 | 99 | BAC0462\|zntR/yhdM\|sp\|P0ACS5\|ZNTR_ECO |
| 1166_chromosome | znuB/yebI | *Phytobacter diazotrophicus* | Pd-PT1 | | EDLNFE_00917 | BAC0464\|znuB/yebI\|sp\|P39832\|ZNUB_ECO | 93.103 | 261 | 18 | 0 | 1 | 261 | 1 | 261 | 2,35E-158 | 476 | 100 | BAC0464\|znuB/yebI\|sp\|P39832\|ZNUB_ECOL |
| 1166_chromosome | znuC/yebM | *Phytobacter diazotrophicus* | Pd-PT1 | | EDLNFE_00918 | BAC0465\|znuC/yebM\|sp\|P0A9X1\|ZNUC_EC | 88 | 250 | 30 | 0 | 1 | 250 | 1 | 250 | 2,53E-148 | 450 | 99 | BAC0465\|znuC/yebM\|sp\|P0A9X1\|ZNUC_ECO |
| 1166_chromosome | zraR/hydH | *Phytobacter diazotrophicus* | Pd-PT1 | | EDLNFE_04633 | BAC0467\|zraR/hydH\|sp\|P14375\|ZRAR_ECO | 83.296 | 443 | 72 | 1 | 1 | 443 | 1 | 441 | 0 | 745 | 100 | BAC0467\|zraR/hydH\|sp\|P14375\|ZRAR_ECOL |
| 1166_chromosome | zupT/ygiE | *Phytobacter diazotrophicus* | Pd-PT1 | | EDLNFE_03544 | BAC0469\|zupT/ygiE\|sp\|P0A8H3\|ZUPT_ECO | 88.803 | 259 | 27 | 1 | 1 | 259 | 1 | 257 | 9,00E-142 | 431 | 100 | BAC0469\|zupT/ygiE\|sp\|P0A8H3\|ZUPT_ECOL |
| 1166_chromosome | zur/yjbK | *Phytobacter diazotrophicus* | Pd-PT1 | | EDLNFE_04691 | BAC0470\|zur/yjbK\|sp\|P0AC51\|ZUR_ECOLI | 88.304 | 171 | 20 | 0 | 1 | 171 | 1 | 171 | 2.17e-114 | 317 | 100 | BAC0470\|zur/yjbK\|sp\|P0AC51\|ZUR_ECOLI |
| 1166_plasmid_1 | merA | *Phytobacter diazotrophicus* | Pd-PT1 | 1 | JIFOKG_0034 | sp\|P94702\|MERA_ENTAG | 99.465 | 561 | 3 | 0 | 1 | 561 | 1 | 561 | 0 | 1131 | 100 | sp\|P94702\|MERA_ENTAG |
| 1166_plasmid_1 | merC | *Phytobacter diazotrophicus* | Pd-PT1 | 1 | JIFOKG_0033 | BAC0664\|merC\|tr\|O66048\|O66048_PSEST | 80.142 | 141 | 28 | 0 | 1 | 141 | 1 | 141 | 2,01E-63 | 226 | 100 | BAC0664\|merC\|tr\|O66048\|O66048_PSEST |
| 1166_plasmid_1 | merD | *Phytobacter diazotrophicus* | Pd-PT1 | 1 | JIFOKG_0035 | sp\|P0A2Q7\|MERD_ENTAG | 100 | 121 | 0 | 0 | 1 | 121 | 1 | 121 | 1.72e-83 | 235 | 100 | sp\|P0A2Q7\|MERD_ENTAG |
| 1166_plasmid_1 | merE | *Phytobacter diazotrophicus* | Pd-PT1 | 1 | JIFOKG_0036 | BAC0672\|merE\|tr\|Q79BE4\|Q79BE4_PSEST | 96.154 | 78 | 3 | 0 | 1 | 78 | 1 | 78 | 2,00E-51 | 150 | 100 | BAC0672\|merE\|tr\|Q79BE4\|Q79BE4_PSEST |
| 1166_plasmid_1 | merP | *Phytobacter diazotrophicus* | Pd-PT1 | 1 | JIFOKG_0032 | sp\|P0A218\|MERP_ENTCL | 100 | 91 | 0 | 0 | 1 | 91 | 1 | 91 | 9,90E-49 | 182 | 100 | sp\|P0A218\|MERP_ENTCL |
| 1166_plasmid_1 | merR | *Phytobacter diazotrophicus* | Pd-PT1 | 1 | JIFOKG_0030 | BAC0689\|merR\|tr\|Q934S8\|Q934S8_THIFE | 88.742 | 151 | 17 | 0 | 1 | 151 | 1 | 151 | 1.76e-98 | 275 | 100 | BAC0689\|merR\|tr\|Q934S8\|Q934S8_THIFE |
| 1166_plasmid_1 | merT | *Phytobacter diazotrophicus* | Pd-PT1 | 1 | JIFOKG_0031 | sp\|P94700\|MERT_ENTAG | 100 | 120 | 0 | 0 | 2 | 121 | 7 | 126 | 2.75e-84 | 237 | 99 | sp\|P94700\|MERT_ENTAG |
| 1166_plasmid_1 | qacEdelta1 | *Phytobacter diazotrophicus* | Pd-PT1 | 1 | JIFOKG_0061 | BAC0323\|qacEdelta1\|tr\|Q7BQY4\|Q7BQY4_P | 100 | 115 | 0 | 0 | 1 | 115 | 1 | 115 | 2,07E-61 | 219 | 100 | BAC0323\|qacEdelta1\|tr\|Q7BQY4\|Q7BQY4_PS |
| 12383_chromosome | acrA | *Phytobacter diazotrophicus* | Pd-PT1 | | OLGAIN_04534 | BAC0005\|acrA\|sp\|P0AE06\|ACRA_ECOLI | 84.171 | 398 | 62 | 1 | 1 | 398 | 1 | 397 | 0 | 642 | 100 | BAC0005\|acrA\|sp\|P0AE06\|ACRA_ECOLI |
| 12383_chromosome | acrB | *Phytobacter diazotrophicus* | Pd-PT1 | | OLGAIN_04535 | BAC0006\|acrB\|sp\|P31224\|ACRB_ECOLI | 89.228 | 1049 | 113 | 0 | 1 | 1049 | 1 | 1049 | 0 | 1907 | 100 | BAC0006\|acrB\|sp\|P31224\|ACRB_ECOLI |
| 12383_chromosome | acrD | *Phytobacter diazotrophicus* | Pd-PT1 | | OLGAIN_01459 | BAC0563\|acrD\|tr\|Q8ZN77\|Q8ZN77_SALTY | 90.725 | 1035 | 96 | 0 | 1 | 1035 | 1 | 1035 | 0 | 1945 | 99 | BAC0563\|acrD\|tr\|Q8ZN77\|Q8ZN77_SALTY |
| 12383_chromosome | actP/yjcG | *Phytobacter diazotrophicus* | Pd-PT1 | | OLGAIN_05395 | BAC0564\|actP/yjcG\|sp\|P32705\|ACTP_ECOL | 90.71 | 549 | 51 | 0 | 1 | 549 | 1 | 549 | 0 | 1009 | 100 | BAC0564\|actP/yjcG\|sp\|P32705\|ACTP_ECOLI |
| 12383_chromosome | arsB | *Phytobacter diazotrophicus* | Pd-PT1 | | OLGAIN_03064 | BAC0577\|arsB\|sp\|P74985\|ARSB_YEREN | 90.443 | 429 | 41 | 0 | 1 | 429 | 1 | 429 | 0 | 769 | 100 | BAC0577\|arsB\|sp\|P74985\|ARSB_YEREN |
| 12383_chromosome | arsC | *Phytobacter diazotrophicus* | Pd-PT1 | | OLGAIN_02529 | BAC0584\|arsC\|sp\|O50595\|ARSC_ACIMA | 92.199 | 141 | 11 | 0 | 1 | 141 | 1 | 141 | 3,26E-80 | 269 | 100 | BAC0584\|arsC\|sp\|O50595\|ARSC_ACIMA |
| 12383_chromosome | arsH | *Phytobacter diazotrophicus* | Pd-PT1 | | OLGAIN_03062 | BAC0034\|arsH\|tr\|E8PS81\|E8PS81_YERPE | 92.241 | 232 | 18 | 0 | 1 | 232 | 1 | 232 | 7,10E-150 | 450 | 100 | BAC0034\|arsH\|tr\|E8PS81\|E8PS81_YERPE |
| 12383_chromosome | arsR | *Phytobacter diazotrophicus* | Pd-PT1 | | OLGAIN_03063 | BAC0588\|arsR\|tr\|P74986\|P74986_YEREN | 82.178 | 101 | 17 | 1 | 1 | 100 | 1 | 101 | 9.43e-59 | 172 | 94 | BAC0588\|arsR\|tr\|P74986\|P74986_YEREN |
| 12383_chromosome | baeR | *Phytobacter diazotrophicus* | Pd-PT1 | | OLGAIN_01801 | BAC0039\|baeR\|sp\|P69228\|BAER_ECOLI | 93.75 | 240 | 15 | 0 | 1 | 240 | 1 | 240 | 7,63E-154 | 461 | 100 | BAC0039\|baeR\|sp\|P69228\|BAER_ECOLI |
| 12383_chromosome | bcr | *Phytobacter diazotrophicus* | Pd-PT1 | | OLGAIN_01693 | BAC0041\|bcr\|sp\|P28246\|BCR_ECOLI | 85.859 | 396 | 56 | 0 | 1 | 396 | 1 | 396 | 0 | 662 | 99 | BAC0041\|bcr\|sp\|P28246\|BCR_ECOLI |
| 12383_chromosome | bhsA/ycfR/com | *Phytobacter diazotrophicus* | Pd-PT1 | | OLGAIN_02178 | BAC0049\|bhsA/ycfR/comC\|sp\|P0AB40\|BHSA | 81.176 | 85 | 16 | 0 | 1 | 85 | 1 | 85 | 2,21E-31 | 141 | 100 | BAC0049\|bhsA/ycfR/comC\|sp\|P0AB40\|BHSA_ |
| 12383_chromosome | copA | *Phytobacter diazotrophicus* | Pd-PT1 | | OLGAIN_04513 | BAC0725\|copA\|sp\|Q59385\|COPA_ECOLI | 85.252 | 834 | 122 | 1 | 1 | 833 | 1 | 834 | 0 | 1394 | 100 | BAC0725\|copA\|sp\|Q59385\|COPA_ECOLI |
| 12383_chromosome | corA | *Phytobacter diazotrophicus* | Pd-PT1 | | OLGAIN_05568 | BAC0641\|corA\|sp\|P0A2R8\|CORA_SALTY | 95.253 | 316 | 15 | 0 | 1 | 316 | 1 | 316 | 0 | 616 | 100 | BAC0641\|corA\|sp\|P0A2R8\|CORA_SALTY |
| 12383_chromosome | corC | *Phytobacter diazotrophicus* | Pd-PT1 | | OLGAIN_04081 | BAC0088\|corC\|sp\|P0A2L3\|CORC_SALTY | 93.836 | 292 | 17 | 1 | 1 | 291 | 1 | 292 | 0 | 529 | 100 | BAC0088\|corC\|sp\|P0A2L3\|CORC_SALTY |
| 12383_chromosome | corD | *Phytobacter diazotrophicus* | Pd-PT1 | | OLGAIN_04961 | BAC0644\|corD\|sp\|Q56017\|APAG_SALTY | 84.8 | 125 | 19 | 0 | 1 | 125 | 1 | 125 | 2.34e-77 | 220 | 100 | BAC0644\|corD\|sp\|Q56017\|APAG_SALTY |
| 12383_chromosome | cpxA | *Phytobacter diazotrophicus* | Pd-PT1 | | OLGAIN_05689 | BAC0532\|cpxA\|tr\|C4WZK5\|C4WZK5_KLEPN | 94.311 | 457 | 26 | 0 | 1 | 457 | 1 | 457 | 0 | 820 | 100 | BAC0532\|cpxA\|tr\|C4WZK5\|C4WZK5_KLEPN |
| 12383_chromosome | cpxR | *Phytobacter diazotrophicus* | Pd-PT1 | | OLGAIN_05688 | BAC0533\|cpxR\|tr\|C4WZK6\|C4WZK6_KLEPN | 96.121 | 232 | 9 | 0 | 1 | 232 | 1 | 232 | 4.62e-155 | 425 | 100 | BAC0533\|cpxR\|tr\|C4WZK6\|C4WZK6_KLEPN |
| 12383_chromosome | cueR/ybbI | *Phytobacter diazotrophicus* | Pd-PT1 | | OLGAIN_04471 | BAC0105\|cueR/ybbI\|sp\|P0A9G4\|CUER_ECO | 84.328 | 134 | 21 | 0 | 1 | 134 | 1 | 134 | 2.71e-86 | 243 | 97 | BAC0105\|cueR/ybbI\|sp\|P0A9G4\|CUER_ECO |
| 12383_chromosome | cutA | *Phytobacter diazotrophicus* | Pd-PT1 | | OLGAIN_05307 | BAC0113\|cutA\|sp\|P69488\|CUTA_ECOLI | 80.392 | 102 | 20 | 0 | 6 | 107 | 11 | 112 | 8.94e-61 | 177 | 95 | BAC0113\|cutA\|sp\|P69488\|CUTA_ECOLI |
| 12383_chromosome | cutE/lnt | *Phytobacter diazotrophicus* | Pd-PT1 | | OLGAIN_04082 | BAC0115\|cutE/lnt\|sp\|P23930\|LNT_ECOLI | 83.398 | 512 | 85 | 0 | 1 | 512 | 1 | 512 | 0 | 882 | 100 | BAC0115\|cutE/lnt\|sp\|P23930\|LNT_ECOLI |
| 12383_chromosome | dsbA | *Phytobacter diazotrophicus* | Pd-PT1 | | OLGAIN_05749 | BAC0136\|dsbA\|sp\|P0AEG4\|DSBA_ECOLI | 80.769 | 208 | 39 | 1 | 1 | 207 | 1 | 208 | 3,51E-114 | 360 | 100 | BAC0136\|dsbA\|sp\|P0AEG4\|DSBA_ECOLI |
| 12383_chromosome | dsbB | *Phytobacter diazotrophicus* | Pd-PT1 | | OLGAIN_03351 | BAC0137\|dsbB\|sp\|P0A6M2\|DSBB_ECOLI | 82.955 | 176 | 30 | 0 | 1 | 176 | 1 | 176 | 1.18e-112 | 313 | 100 | BAC0137\|dsbB\|sp\|P0A6M2\|DSBB_ECOLI |
| 12383_chromosome | dsbC | *Phytobacter diazotrophicus* | Pd-PT1 | | OLGAIN_00955 | BAC0138\|dsbC\|sp\|P0AEG6\|DSBC_ECOLI | 82.278 | 237 | 41 | 1 | 1 | 237 | 1 | 236 | 5,42E-135 | 412 | 100 | BAC0138\|dsbC\|sp\|P0AEG6\|DSBC_ECOLI |
| 12383_chromosome | emmdR | *Phytobacter diazotrophicus* | Pd-PT1 | | OLGAIN_01928 | BAC0146\|emmdR\|tr\|D5CJ69\|D5CJ69_ENTC | 89.542 | 459 | 48 | 0 | 1 | 459 | 1 | 459 | 0 | 825 | 99 | BAC0146\|emmdR\|tr\|D5CJ69\|D5CJ69_ENTCC |
| 12383_chromosome | emrA | *Phytobacter diazotrophicus* | Pd-PT1 | | OLGAIN_01224 | BAC0147\|emrA\|sp\|P27303\|EMRA_ECOLI | 83.077 | 390 | 66 | 0 | 1 | 390 | 1 | 390 | 0 | 659 | 100 | BAC0147\|emrA\|sp\|P27303\|EMRA_ECOLI |
| 12383_chromosome | emrB | *Phytobacter diazotrophicus* | Pd-PT1 | | OLGAIN_01223 | BAC0148\|emrB\|sp\|P0AEJ0\|EMRB_ECOLI | 94.024 | 502 | 30 | 0 | 1 | 502 | 1 | 502 | 0 | 939 | 98 | BAC0148\|emrB\|sp\|P0AEJ0\|EMRB_ECOLI |
| 12383_chromosome | emrD | *Phytobacter diazotrophicus* | Pd-PT1 | | OLGAIN_00027 | BAC0149\|emrD\|sp\|P31442\|EMRD_ECOLI | 82.308 | 390 | 69 | 0 | 1 | 390 | 1 | 390 | 0 | 566 | 94 | BAC0149\|emrD\|sp\|P31442\|EMRD_ECOLI |
| 12383_chromosome | emrR | *Phytobacter diazotrophicus* | Pd-PT1 | | OLGAIN_01225 | BAC0559\|emrR\|sp\|P0ACR9\|MPRA_ECOLI | 91.429 | 175 | 15 | 0 | 1 | 175 | 1 | 175 | 1,52E-105 | 335 | 99 | BAC0559\|emrR\|sp\|P0ACR9\|MPRA_ECOLI |
| 12383_chromosome | fabI | *Phytobacter diazotrophicus* | Pd-PT1 | | OLGAIN_02632 | BAC0156\|fabI\|sp\|P0AEK4\|FABI_ECOLI | 93.893 | 262 | 16 | 0 | 1 | 262 | 1 | 262 | 0 | 510 | 100 | BAC0156\|fabI\|sp\|P0AEK4\|FABI_ECOLI |
| 12383_chromosome | fieF/yiip | *Phytobacter diazotrophicus* | Pd-PT1 | | OLGAIN_05686 | BAC0167\|fieF/yiip\|sp\|P69380\|FIEF_ECOLI | 88.356 | 292 | 34 | 0 | 1 | 292 | 1 | 292 | 0 | 516 | 99 | BAC0167\|fieF/yiip\|sp\|P69380\|FIEF_ECOLI |
| 12383_chromosome | glpF | *Phytobacter diazotrophicus* | Pd-PT1 | | OLGAIN_05673 | BAC0181\|glpF\|sp\|P0AER0\|GLPF_ECOLI | 89.362 | 282 | 29 | 1 | 1 | 282 | 1 | 281 | 0 | 515 | 100 | BAC0181\|glpF\|sp\|P0AER0\|GLPF_ECOLI |
| 12383_chromosome | ibpA | *Phytobacter diazotrophicus* | Pd-PT1 | | OLGAIN_00017 | BAC0194\|ibpA\|sp\|P0C054\|IBPA_ECOLI | 94.161 | 137 | 8 | 0 | 1 | 137 | 1 | 137 | 9,34E-80 | 265 | 100 | BAC0194\|ibpA\|sp\|P0C054\|IBPA_ECOLI |
| 12383_chromosome | ibpB | *Phytobacter diazotrophicus* | Pd-PT1 | | OLGAIN_00018 | BAC0195\|ibpB\|sp\|P0C058\|IBPB_ECOLI | 80.986 | 142 | 27 | 0 | 1 | 142 | 1 | 142 | 2,54E-70 | 244 | 100 | BAC0195\|ibpB\|sp\|P0C058\|IBPB_ECOLI |
| 12383_chromosome | iclR | *Phytobacter diazotrophicus* | Pd-PT1 | | OLGAIN_05467 | BAC0196\|iclR\|sp\|P16528\|ICLR_ECOLI | 87.591 | 274 | 34 | 0 | 1 | 274 | 1 | 274 | 0 | 497 | 99 | BAC0196\|iclR\|sp\|P16528\|ICLR_ECOLI |
| 12383_chromosome | kexD | *Phytobacter diazotrophicus* | Pd-PT1 | | OLGAIN_02449 | BAC0492\|kexD\|tr\|A6TA71\|A6TA71_KLEP7 | 85.921 | 1037 | 146 | 0 | 1 | 1037 | 1 | 1037 | 0 | 1835 | 99 | BAC0492\|kexD\|tr\|A6TA71\|A6TA71_KLEP7 |
| 12383_chromosome | kpnE | *Phytobacter diazotrophicus* | Pd-PT1 | | OLGAIN_02550 | BAC0476\|kpnE\|tr\|C4X7Z3\|C4X7Z3_KLEPN | 81.667 | 120 | 22 | 0 | 1 | 120 | 1 | 120 | 1.63e-65 | 189 | 100 | BAC0476\|kpnE\|tr\|C4X7Z3\|C4X7Z3_KLEPN |
| 12383_chromosome | kpnF | *Phytobacter diazotrophicus* | Pd-PT1 | | OLGAIN_02551 | BAC0477\|kpnF\|tr\|C4X7Z4\|C4X7Z4_KLEPN | 83.486 | 109 | 18 | 0 | 1 | 109 | 1 | 109 | 6.4e-63 | 182 | 100 | BAC0477\|kpnF\|tr\|C4X7Z4\|C4X7Z4_KLEPN |
| 12383_chromosome | kpnO | *Phytobacter diazotrophicus* | Pd-PT1 | | OLGAIN_01674 | BAC0529\|kpnO\|tr\|C4XBC3\|C4XBC3_KLEPN | 82.4 | 375 | 54 | 3 | 1 | 373 | 1 | 365 | 0 | 606 | 100 | BAC0529\|kpnO\|tr\|C4XBC3\|C4XBC3_KLEPN |
| 12383_chromosome | marA | *Phytobacter diazotrophicus* | Pd-PT1 | | OLGAIN_02951 | BAC0560\|marA\|sp\|P0ACH5\|MARA_ECOLI | 92.126 | 127 | 10 | 0 | 1 | 127 | 1 | 127 | 2,63E-71 | 245 | 100 | BAC0560\|marA\|sp\|P0ACH5\|MARA_ECOLI |
| 12383_chromosome | marR | *Phytobacter diazotrophicus* | Pd-PT1 | | OLGAIN_02950 | BAC0561\|marR\|sp\|P27245\|MARR_ECOLI | 86.806 | 144 | 19 | 0 | 11 | 154 | 1 | 144 | 8.17e-94 | 263 | 94 | BAC0561\|marR\|sp\|P27245\|MARR_ECOLI |
| 12383_chromosome | mdfA/cmr | *Phytobacter diazotrophicus* | Pd-PT1 | | OLGAIN_03881 | BAC0208\|mdfA/cmr\|sp\|P0AEY8\|MDFA_ECO | 87.286 | 409 | 52 | 0 | 1 | 409 | 1 | 409 | 0 | 716 | 99 | BAC0208\|mdfA/cmr\|sp\|P0AEY8\|MDFA_ECOL |
| 12383_chromosome | mdtB/yegN | *Phytobacter diazotrophicus* | Pd-PT1 | | OLGAIN_01805 | BAC0211\|mdtB/yegN\|sp\|P76398\|MDTB_ECO | 90.192 | 1040 | 102 | 0 | 1 | 1040 | 1 | 1040 | 0 | 1837 | 100 | BAC0211\|mdtB/yegN\|sp\|P76398\|MDTB_ECO |
| 12383_chromosome | mdtC/yegO | *Phytobacter diazotrophicus* | Pd-PT1 | | OLGAIN_01804 | BAC0212\|mdtC/yegO\|sp\|P76399\|MDTC_ECO | 89.561 | 1025 | 107 | 0 | 1 | 1025 | 1 | 1025 | 0 | 1819 | 100 | BAC0212\|mdtC/yegO\|sp\|P76399\|MDTC_ECO |
| 12383_chromosome | mdtG/yceE | *Phytobacter diazotrophicus* | Pd-PT1 | | OLGAIN_02115 | BAC0215\|mdtG/yceE\|sp\|P25744\|MDTG_ECO | 83.168 | 404 | 68 | 0 | 2 | 405 | 5 | 408 | 0 | 660 | 99 | BAC0215\|mdtG/yceE\|sp\|P25744\|MDTG_ECO |
| 12383_chromosome | mdtK/ydhE | *Phytobacter diazotrophicus* | Pd-PT1 | | OLGAIN_02345 | BAC0218\|mdtK/ydhE\|sp\|P37340\|MDTK_ECO | 89.278 | 457 | 49 | 0 | 1 | 457 | 1 | 457 | 0 | 814 | 100 | BAC0218\|mdtK/ydhE\|sp\|P37340\|MDTK_ECO |
| 12383_chromosome | mgtA | *Phytobacter diazotrophicus* | Pd-PT1 | | OLGAIN_05179 | BAC0087\|mgtA\|sp\|P0ABB8\|ATMA_ECOLI | 85.128 | 901 | 131 | 1 | 1 | 901 | 1 | 898 | 0 | 1600 | 100 | BAC0087\|mgtA\|sp\|P0ABB8\|ATMA_ECOLI |
| 12383_chromosome | mntH/yfeP | *Phytobacter diazotrophicus* | Pd-PT1 | | OLGAIN_01500 | BAC0251\|mntH/yfeP\|sp\|P0A769\|MNTH_ECO | 90.291 | 412 | 40 | 0 | 1 | 412 | 1 | 412 | 0 | 731 | 100 | BAC0251\|mntH/yfeP\|sp\|P0A769\|MNTH_ECO |
| 12383_chromosome | mntP/yebN | *Phytobacter diazotrophicus* | Pd-PT1 | | OLGAIN_03378 | BAC0252\|mntP/yebN\|sp\|P76264\|MNTP_ECO | 82.796 | 186 | 32 | 0 | 1 | 186 | 1 | 186 | 2.72e-113 | 316 | 99 | BAC0252\|mntP/yebN\|sp\|P76264\|MNTP_ECO |
| 12383_chromosome | mntR | *Phytobacter diazotrophicus* | Pd-PT1 | | OLGAIN_03939 | BAC0253\|mntR\|sp\|P0A9F1\|MNTR_ECOLI | 89.542 | 153 | 15 | 1 | 1 | 152 | 1 | 153 | 6,73E-81 | 269 | 97 | BAC0253\|mntR\|sp\|P0A9F1\|MNTR_ECOLI |
| 12383_chromosome | modA | *Phytobacter diazotrophicus* | Pd-PT1 | | OLGAIN_03996 | BAC0609\|modA\|sp\|P37329\|MODA_ECOLI | 83.529 | 255 | 42 | 0 | 1 | 255 | 1 | 255 | 6.3e-160 | 439 | 99 | BAC0609\|modA\|sp\|P37329\|MODA_ECOLI |
| 12383_chromosome | modB | *Phytobacter diazotrophicus* | Pd-PT1 | | OLGAIN_03995 | BAC0610\|modB\|sp\|P0AF01\|MODB_ECOLI | 91.703 | 229 | 19 | 0 | 1 | 229 | 1 | 229 | 1.23e-140 | 388 | 100 | BAC0610\|modB\|sp\|P0AF01\|MODB_ECOLI |
| 12383_chromosome | modC | *Phytobacter diazotrophicus* | Pd-PT1 | | OLGAIN_03994 | BAC0611\|modC\|sp\|P09833\|MODC_ECOLI | 85.795 | 352 | 50 | 0 | 1 | 352 | 1 | 352 | 0 | 583 | 100 | BAC0611\|modC\|sp\|P09833\|MODC_ECOLI |
| 12383_chromosome | modE | *Phytobacter diazotrophicus* | Pd-PT1 | | OLGAIN_03999 | BAC0608\|modE\|sp\|P0A9G8\|MODE_ECOLI | 82.061 | 262 | 47 | 0 | 1 | 262 | 1 | 262 | 1.69e-141 | 393 | 100 | BAC0608\|modE\|sp\|P0A9G8\|MODE_ECOLI |
| 12383_chromosome | nfsA | *Phytobacter diazotrophicus* | Pd-PT1 | | OLGAIN_03865 | BAC0540\|nfsA\|sp\|P17117\|NFSA_ECOLI | 81.667 | 240 | 44 | 0 | 1 | 240 | 1 | 240 | 3,13E-128 | 398 | 100 | BAC0540\|nfsA\|sp\|P17117\|NFSA_ECOLI |
| 12383_chromosome | nikA | *Phytobacter diazotrophicus* | Pd-PT1 | | OLGAIN_00322 | BAC0270\|nikA\|sp\|P33590\|NIKA_ECOLI | 80.88 | 523 | 100 | 0 | 1 | 523 | 2 | 524 | 0 | 899 | 100 | BAC0270\|nikA\|sp\|P33590\|NIKA_ECOLI |
| 12383_chromosome | nikB | *Phytobacter diazotrophicus* | Pd-PT1 | | OLGAIN_00321 | BAC0271\|nikB\|sp\|P33591\|NIKB_ECOLI | 84.076 | 314 | 50 | 0 | 1 | 314 | 1 | 314 | 0 | 548 | 100 | BAC0271\|nikB\|sp\|P33591\|NIKB_ECOLI |
| 12383_chromosome | nikC | *Phytobacter diazotrophicus* | Pd-PT1 | | OLGAIN_00320 | BAC0272\|nikC\|sp\|P0AFA9\|NIKC_ECOLI | 84.477 | 277 | 43 | 0 | 1 | 277 | 1 | 277 | 5.59e-163 | 449 | 100 | BAC0272\|nikC\|sp\|P0AFA9\|NIKC_ECOLI |
| 12383_chromosome | nikR | *Phytobacter diazotrophicus* | Pd-PT1 | | OLGAIN_00317 | BAC0275\|nikR\|sp\|P0A6Z6\|NIKR_ECOLI | 81.818 | 132 | 24 | 0 | 1 | 132 | 1 | 132 | 2.55e-68 | 198 | 89 | BAC0275\|nikR\|sp\|P0A6Z6\|NIKR_ECOLI |
| 12383_chromosome | oqxA | *Phytobacter diazotrophicus* | Pd-PT1 | | OLGAIN_03241 | BAC0294\|oqxA\|tr\|Q69HW3\|Q69HW3_ECOL | 90.537 | 391 | 37 | 0 | 1 | 391 | 1 | 391 | 0 | 684 | 100 | BAC0294\|oqxA\|tr\|Q69HW3\|Q69HW3_ECOLX |
| 12383_chromosome | oqxB | *Phytobacter diazotrophicus* | Pd-PT1 | | OLGAIN_03242 | BAC0295\|oqxB\|tr\|Q69HW2\|Q69HW2_ECOL | 96.952 | 1050 | 32 | 0 | 1 | 1050 | 1 | 1050 | 0 | 2056 | 100 | BAC0295\|oqxB\|tr\|Q69HW2\|Q69HW2_ECOLX |
| 12383_chromosome | ostA/lptD | *Phytobacter diazotrophicus* | Pd-PT1 | | OLGAIN_04957 | BAC0296\|ostA/lptD\|sp\|P31554\|LPTD_ECOLI | 82.398 | 784 | 134 | 3 | 9 | 788 | 1 | 784 | 0 | 1366 | 99 | BAC0296\|ostA/lptD\|sp\|P31554\|LPTD_ECOLI |
| 12383_chromosome | oxyRkp | *Phytobacter diazotrophicus* | Pd-PT1 | | OLGAIN_05636 | BAC0536\|oxyRkp\|tr\|C4WZN6\|C4WZN6_KLE | 97.705 | 305 | 7 | 0 | 1 | 305 | 1 | 305 | 0 | 611 | 100 | BAC0536\|oxyRkp\|tr\|C4WZN6\|C4WZN6_KLEP |
| 12383_chromosome | pcoA | *Phytobacter diazotrophicus* | Pd-PT1 | | OLGAIN_02049 | BAC0303\|pcoA\|sp\|Q47452\|PCOA_ECOLX | 100 | 605 | 0 | 0 | 1 | 605 | 1 | 605 | 0 | 1255 | 100 | BAC0303\|pcoA\|sp\|Q47452\|PCOA_ECOLX |
| 12383_chromosome | pcoB | *Phytobacter diazotrophicus* | Pd-PT1 | | OLGAIN_02050 | BAC0304\|pcoB\|sp\|Q47453\|PCOB_ECOLX | 100 | 296 | 0 | 0 | 3 | 298 | 1 | 296 | 0 | 609 | 99 | BAC0304\|pcoB\|sp\|Q47453\|PCOB_ECOLX |
| 12383_chromosome | pcoC | *Phytobacter diazotrophicus* | Pd-PT1 | | OLGAIN_02051 | BAC0305\|pcoC\|sp\|Q47454\|PCOC_ECOLX | 100 | 126 | 0 | 0 | 1 | 126 | 1 | 126 | 1,04E-75 | 256 | 100 | BAC0305\|pcoC\|sp\|Q47454\|PCOC_ECOLX |

| | | | | | | | | | | | | | | | | | | |
|---|---|---|---|---|---|---|---|---|---|---|---|---|---|---|---|---|---|---|
| 12383_chromosome | pcoD | *Phytobacter diazotrophicus* | Pd-PT1 | | OLGAIN_02052 | BAC0306\|pcoD\|sp\|Q47455\|PCOD_ECOLX | 99.676 | 309 | 1 | 0 | 1 | 309 | 1 | 309 | 0 | 611 | 100 | BAC0306\|pcoD\|sp\|Q47455\|PCOD_ECOLX |
| 12383_chromosome | pcoE | *Phytobacter diazotrophicus* | Pd-PT1 | | OLGAIN_02055 | BAC0307\|pcoE\|sp\|Q47459\|PCOE_ECOLX | 90.972 | 144 | 13 | 0 | 1 | 144 | 1 | 144 | 1.94e-83 | 237 | 100 | BAC0307\|pcoE\|sp\|Q47459\|PCOE_ECOLX |
| 12383_chromosome | pcoR | *Phytobacter diazotrophicus* | Pd-PT1 | | OLGAIN_02053 | BAC0308\|pcoR\|sp\|Q47456\|PCOR_ECOLX | 99.558 | 226 | 1 | 0 | 1 | 226 | 1 | 226 | 4.31e-167 | 455 | 100 | BAC0308\|pcoR\|sp\|Q47456\|PCOR_ECOLX |
| 12383_chromosome | pcoS | *Phytobacter diazotrophicus* | Pd-PT1 | | OLGAIN_02054 | BAC0309\|pcoS\|sp\|Q47457\|PCOS_ECOLX | 98.712 | 466 | 6 | 0 | 1 | 466 | 1 | 466 | 0 | 945 | 100 | BAC0309\|pcoS\|sp\|Q47457\|PCOS_ECOLX |
| 12383_chromosome | phoB | *Phytobacter diazotrophicus* | Pd-PT1 | | OLGAIN_02196 | BAC0530\|phoB\|tr\|C4X6T6\|C4X6T6_KLEPN | 90.991 | 222 | 20 | 0 | 1 | 222 | 15 | 236 | 3,26E-136 | 417 | 99 | BAC0530\|phoB\|tr\|C4X6T6\|C4X6T6_KLEPN |
| 12383_chromosome | phoR | *Phytobacter diazotrophicus* | Pd-PT1 | | OLGAIN_02195 | BAC0531\|phoR\|tr\|C4X6T5\|C4X6T5_KLEPN | 81.59 | 478 | 87 | 1 | 1 | 477 | 5 | 482 | 0 | 827 | 99 | BAC0531\|phoR\|tr\|C4X6T5\|C4X6T5_KLEPN |
| 12383_chromosome | pitA | *Phytobacter diazotrophicus* | Pd-PT1 | | OLGAIN_00270 | BAC0312\|pitA\|sp\|P0AFJ7\|PITA_ECOLI | 85.972 | 499 | 69 | 1 | 1 | 498 | 1 | 499 | 0 | 844 | 100 | BAC0312\|pitA\|sp\|P0AFJ7\|PITA_ECOLI |
| 12383_chromosome | pstA | *Phytobacter diazotrophicus* | Pd-PT1 | | OLGAIN_05790 | BAC0315\|pstA\|sp\|P07654\|PSTA_ECOLI | 91.525 | 295 | 25 | 0 | 1 | 295 | 1 | 295 | 0 | 544 | 100 | BAC0315\|pstA\|sp\|P07654\|PSTA_ECOLI |
| 12383_chromosome | pstB | *Phytobacter diazotrophicus* | Pd-PT1 | | OLGAIN_05791 | BAC0316\|pstB\|sp\|P0AAH0\|PSTB_ECOLI | 97.276 | 257 | 7 | 0 | 1 | 257 | 1 | 257 | 0 | 526 | 100 | BAC0316\|pstB\|sp\|P0AAH0\|PSTB_ECOLI |
| 12383_chromosome | pstC | *Phytobacter diazotrophicus* | Pd-PT1 | | OLGAIN_05789 | BAC0317\|pstC\|sp\|P0AGH8\|PSTC_ECOLI | 94.984 | 319 | 16 | 0 | 1 | 319 | 1 | 319 | 0 | 594 | 100 | BAC0317\|pstC\|sp\|P0AGH8\|PSTC_ECOLI |
| 12383_chromosome | pstS | *Phytobacter diazotrophicus* | Pd-PT1 | | OLGAIN_05788 | BAC0318\|pstS\|sp\|P0AG82\|PSTS_ECOLI | 87.861 | 346 | 42 | 0 | 1 | 346 | 1 | 346 | 0 | 602 | 100 | BAC0318\|pstS\|sp\|P0AG82\|PSTS_ECOLI |
| 12383_chromosome | rcnR/yohL | *Phytobacter diazotrophicus* | Pd-PT1 | | OLGAIN_01349 | BAC0332\|rcnR/yohL\|sp\|P64530\|RCNR_ECC | 87.778 | 90 | 11 | 0 | 1 | 90 | 1 | 90 | 2,23E-39 | 161 | 100 | BAC0332\|rcnR/yohL\|sp\|P64530\|RCNR_ECOL |
| 12383_chromosome | robA | *Phytobacter diazotrophicus* | Pd-PT1 | | OLGAIN_05035 | BAC0334\|robA\|sp\|P0ACI0\|ROB_ECOLI | 81.315 | 289 | 54 | 0 | 1 | 289 | 1 | 289 | 2,26E-164 | 494 | 100 | BAC0334\|robA\|sp\|P0ACI0\|ROB_ECOLI |
| 12383_chromosome | rpoS | *Phytobacter diazotrophicus* | Pd-PT1 | | OLGAIN_01131 | BAC0335\|rpoS\|sp\|P35540\|RPOS_SHIFL | 98.788 | 330 | 4 | 0 | 1 | 330 | 1 | 330 | 0 | 652 | 100 | BAC0335\|rpoS\|sp\|P35540\|RPOS_SHIFL |
| 12383_chromosome | silA | *Phytobacter diazotrophicus* | Pd-PT1 | | OLGAIN_02042 | BAC0341\|silA\|sp\|Q9ZHC9\|SILA_SALTM | 99.332 | 1048 | 7 | 0 | 1 | 1048 | 1 | 1048 | 0 | 2106 | 100 | BAC0341\|silA\|sp\|Q9ZHC9\|SILA_SALTM |
| 12383_chromosome | silB | *Phytobacter diazotrophicus* | Pd-PT1 | | OLGAIN_02041 | BAC0342\|silB\|sp\|Q9ZHD0\|SILB_SALTM | 96.279 | 430 | 16 | 0 | 1 | 430 | 1 | 430 | 0 | 858 | 100 | BAC0342\|silB\|sp\|Q9ZHD0\|SILB_SALTM |
| 12383_chromosome | silC | *Phytobacter diazotrophicus* | Pd-PT1 | | OLGAIN_02039 | BAC0343\|silC\|sp\|Q9ZHD2\|SILC_SALTM | 96.746 | 461 | 15 | 0 | 1 | 461 | 1 | 461 | 0 | 908 | 100 | BAC0343\|silC\|sp\|Q9ZHD2\|SILC_SALTM |
| 12383_chromosome | silE | *Phytobacter diazotrophicus* | Pd-PT1 | | OLGAIN_02036 | BAC0344\|silE\|sp\|Q9Z4N3\|SILE_SALTM | 80.42 | 143 | 28 | 0 | 1 | 143 | 1 | 143 | 1.19e-84 | 239 | 100 | BAC0344\|silE\|sp\|Q9Z4N3\|SILE_SALTM |
| 12383_chromosome | silF | *Phytobacter diazotrophicus* | Pd-PT1 | | OLGAIN_02040 | tr\|R4WBT7\|R4WBT7_KLEPN | 97.436 | 117 | 3 | 0 | 1 | 117 | 1 | 117 | 1.37e-82 | 232 | 100 | tr\|R4WBT7\|R4WBT7_KLEPN |
| 12383_chromosome | silP | *Phytobacter diazotrophicus* | Pd-PT1 | | OLGAIN_02044 | BAC0346\|silP\|sp\|Q9ZHC7\|SILP_SALTM | 98.157 | 814 | 14 | 1 | 1 | 813 | 11 | 824 | 0 | 1625 | 100 | BAC0346\|silP\|sp\|Q9ZHC7\|SILP_SALTM |
| 12383_chromosome | silR | *Phytobacter diazotrophicus* | Pd-PT1 | | OLGAIN_02038 | BAC0347\|silR\|sp\|Q9ZHD3\|SILR_SALTM | 92.982 | 228 | 14 | 2 | 1 | 226 | 1 | 228 | 1,07E-136 | 419 | 100 | BAC0347\|silR\|sp\|Q9ZHD3\|SILR_SALTM |
| 12383_chromosome | silS | *Phytobacter diazotrophicus* | Pd-PT1 | | OLGAIN_02037 | BAC0348\|silS\|sp\|Q9ZHD4\|SILS_SALTM | 92.713 | 494 | 32 | 3 | 1 | 490 | 1 | 494 | 0 | 922 | 99 | BAC0348\|silS\|sp\|Q9ZHD4\|SILS_SALTM |
| 12383_chromosome | smdA | *Phytobacter diazotrophicus* | Pd-PT1 | | OLGAIN_04566 | BAC0353\|smdA\|tr\|A7VN01\|A7VN01_SERMA | 81.261 | 587 | 110 | 0 | 1 | 587 | 1 | 587 | 0 | 951 | 100 | BAC0353\|smdA\|tr\|A7VN01\|A7VN01_SERMA |
| 12383_chromosome | sodA | *Phytobacter diazotrophicus* | Pd-PT1 | | OLGAIN_05693 | BAC0368\|sodA\|sp\|P00448\|SODM_ECOLI | 97.087 | 206 | 6 | 0 | 1 | 206 | 1 | 206 | 1,32E-136 | 417 | 100 | BAC0368\|sodA\|sp\|P00448\|SODM_ECOLI |
| 12383_chromosome | sodB | *Phytobacter diazotrophicus* | Pd-PT1 | | OLGAIN_02356 | BAC0707\|sodB\|sp\|P0AGD3\|SODF_ECOLI | 90.674 | 193 | 18 | 0 | 1 | 193 | 1 | 193 | 2,05E-117 | 367 | 100 | BAC0707\|sodB\|sp\|P0AGD3\|SODF_ECOLI |
| 12383_chromosome | soxR | *Phytobacter diazotrophicus* | Pd-PT1 | | OLGAIN_05405 | BAC0370\|soxR\|sp\|P0ACS2\|SOXR_ECOLI | 88.816 | 152 | 17 | 0 | 1 | 152 | 1 | 152 | 7,89E-86 | 281 | 100 | BAC0370\|soxR\|sp\|P0ACS2\|SOXR_ECOLI |
| 12383_chromosome | soxS | *Phytobacter diazotrophicus* | Pd-PT1 | | OLGAIN_05406 | BAC0371\|soxS\|sp\|P0A9E2\|SOXS_ECOLI | 90.476 | 105 | 10 | 0 | 1 | 105 | 1 | 105 | 3.8e-69 | 197 | 98 | BAC0371\|soxS\|sp\|P0A9E2\|SOXS_ECOLI |
| 12383_chromosome | sugE | *Phytobacter diazotrophicus* | Pd-PT1 | | OLGAIN_05292 | BAC0378\|sugE\|sp\|P69937\|SUGE_ECOLI | 87.5 | 104 | 13 | 0 | 1 | 104 | 1 | 104 | 3.32e-59 | 172 | 99 | BAC0378\|sugE\|sp\|P69937\|SUGE_ECOLI |
| 12383_chromosome | tolC | *Phytobacter diazotrophicus* | Pd-PT1 | | OLGAIN_00784 | BAC0393\|tolC\|sp\|P02930\|TOLC_ECOLI | 86.57 | 484 | 61 | 2 | 1 | 480 | 1 | 484 | 0 | 825 | 99 | BAC0393\|tolC\|sp\|P02930\|TOLC_ECOLI |
| 12383_chromosome | ychH | *Phytobacter diazotrophicus* | Pd-PT1 | | OLGAIN_03058 | BAC0434\|ychH\|sp\|P0AB49\|YCHH_ECOLI | 88.043 | 92 | 10 | 1 | 1 | 91 | 1 | 92 | 9,57E-32 | 140 | 100 | BAC0434\|ychH\|sp\|P0AB49\|YCHH_ECOLI |
| 12383_chromosome | yieF | *Phytobacter diazotrophicus* | Pd-PT1 | | OLGAIN_05798 | BAC0541\|yieF\|sp\|P0AGE6\|YIEF_ECOLI | 86.631 | 187 | 25 | 0 | 1 | 187 | 1 | 187 | 2.32e-122 | 338 | 99 | BAC0541\|yieF\|sp\|P0AGE6\|YIEF_ECOLI |
| 12383_chromosome | zntR/yhdM | *Phytobacter diazotrophicus* | Pd-PT1 | | OLGAIN_00493 | BAC0462\|zntR/yhdM\|sp\|P0ACS5\|ZNTR_EC | 86.861 | 137 | 18 | 0 | 1 | 137 | 1 | 137 | 9.85e-90 | 252 | 99 | BAC0462\|zntR/yhdM\|sp\|P0ACS5\|ZNTR_ECO |
| 12383_chromosome | znuB/yebI | *Phytobacter diazotrophicus* | Pd-PT1 | | OLGAIN_03423 | BAC0464\|znuB/yebI\|sp\|P39832\|ZNUB_ECO | 93.103 | 261 | 18 | 0 | 1 | 261 | 1 | 261 | 2,35E-158 | 476 | 100 | BAC0464\|znuB/yebI\|sp\|P39832\|ZNUB_ECOL |
| 12383_chromosome | znuC/yebM | *Phytobacter diazotrophicus* | Pd-PT1 | | OLGAIN_03422 | BAC0465\|znuC/yebM\|sp\|P0A9X1\|ZNUC_EC | 88 | 250 | 30 | 0 | 1 | 250 | 1 | 250 | 2,53E-148 | 450 | 99 | BAC0465\|znuC/yebM\|sp\|P0A9X1\|ZNUC_ECC |
| 12383_chromosome | zraR/hydH | *Phytobacter diazotrophicus* | Pd-PT1 | | OLGAIN_05484 | BAC0467\|zraR/hydH\|sp\|P14375\|ZRAR_ECC | 83.296 | 443 | 72 | 1 | 1 | 443 | 1 | 441 | 0 | 745 | 100 | BAC0467\|zraR/hydH\|sp\|P14375\|ZRAR_ECOL |
| 12383_chromosome | zupT/ygiE | *Phytobacter diazotrophicus* | Pd-PT1 | | OLGAIN_00780 | BAC0469\|zupT/ygiE\|sp\|P0A8H3\|ZUPT_ECO | 88.803 | 259 | 27 | 1 | 1 | 259 | 1 | 257 | 9,00E-142 | 431 | 100 | BAC0469\|zupT/ygiE\|sp\|P0A8H3\|ZUPT_ECOL |
| 12383_chromosome | zur/yjbK | *Phytobacter diazotrophicus* | Pd-PT1 | | OLGAIN_05426 | BAC0470\|zur/yjbK\|sp\|P0AC51\|ZUR_ECOLI | 88.304 | 171 | 20 | 0 | 1 | 171 | 1 | 171 | 2.17e-114 | 317 | 100 | BAC0470\|zur/yjbK\|sp\|P0AC51\|ZUR_ECOLI |
| 12388_plasmid_0 | merA | *Phytobacter diazotrophicus* | Pd-PT1 | 1 | FKIHBA_0031 | sp\|P94702\|MERA_ENTAG | 99.465 | 561 | 3 | 0 | 1 | 561 | 1 | 561 | 0 | 1131 | 100 | sp\|P94702\|MERA_ENTAG |
| 12388_plasmid_0 | merC | *Phytobacter diazotrophicus* | Pd-PT1 | 1 | FKIHBA_0030 | BAC0664\|merC\|tr\|O66048\|O66048_PSEST | 80.142 | 141 | 28 | 0 | 1 | 141 | 1 | 141 | 2,01E-63 | 226 | 100 | BAC0664\|merC\|tr\|O66048\|O66048_PSEST |
| 12388_plasmid_0 | merD | *Phytobacter diazotrophicus* | Pd-PT1 | 1 | FKIHBA_0032 | sp\|P0A2Q7\|MERD_ENTAG | 100 | 121 | 0 | 0 | 1 | 121 | 1 | 121 | 1.72e-83 | 235 | 100 | sp\|P0A2Q7\|MERD_ENTAG |
| 12388_plasmid_0 | merE | *Phytobacter diazotrophicus* | Pd-PT1 | 1 | FKIHBA_0033 | BAC0672\|merE\|tr\|Q79BE4\|Q79BE4_PSEST | 96.154 | 78 | 3 | 0 | 1 | 78 | 1 | 78 | 2,00E-51 | 150 | 100 | BAC0672\|merE\|tr\|Q79BE4\|Q79BE4_PSEST |
| 12388_plasmid_0 | merP | *Phytobacter diazotrophicus* | Pd-PT1 | 1 | FKIHBA_0029 | sp\|P0A218\|MERP_ENTCL | 100 | 91 | 0 | 0 | 1 | 91 | 1 | 91 | 9,90E-49 | 182 | 100 | sp\|P0A218\|MERP_ENTCL |
| 12388_plasmid_0 | merR | *Phytobacter diazotrophicus* | Pd-PT1 | 1 | FKIHBA_0027 | BAC0689\|merR\|tr\|Q934S8\|Q934S8_THIFE | 88.742 | 151 | 17 | 0 | 1 | 151 | 1 | 151 | 1.76e-98 | 275 | 100 | BAC0689\|merR\|tr\|Q934S8\|Q934S8_THIFE |
| 12388_plasmid_0 | merT | *Phytobacter diazotrophicus* | Pd-PT1 | 1 | FKIHBA_0028 | sp\|P94700\|MERT_ENTAG | 100 | 120 | 0 | 0 | 2 | 121 | 7 | 126 | 2.75e-84 | 237 | 99 | sp\|P94700\|MERT_ENTAG |
| 12388_plasmid_0 | qacEdelta1 | *Phytobacter diazotrophicus* | Pd-PT1 | 1 | FKIHBA_0111 | BAC0323\|qacEdelta1\|tr\|Q7BQY4\|Q7BQY4_P | 100 | 115 | 0 | 0 | 1 | 115 | 1 | 115 | 2,07E-61 | 219 | 100 | BAC0323\|qacEdelta1\|tr\|Q7BQY4\|Q7BQY4_PS |
| 12388_chromosome | acrA | *Phytobacter diazotrophicus* | Pd-PT1 | | CPNLBF_00904 | BAC0005\|acrA\|sp\|P0AE06\|ACRA_ECOLI | 84.171 | 398 | 62 | 1 | 1 | 398 | 1 | 397 | 0 | 642 | 100 | BAC0005\|acrA\|sp\|P0AE06\|ACRA_ECOLI |
| 12388_chromosome | acrB | *Phytobacter diazotrophicus* | Pd-PT1 | | CPNLBF_00903 | BAC0006\|acrB\|sp\|P31224\|ACRB_ECOLI | 89.228 | 1049 | 113 | 0 | 1 | 1049 | 1 | 1049 | 0 | 1907 | 100 | BAC0006\|acrB\|sp\|P31224\|ACRB_ECOLI |
| 12388_chromosome | acrD | *Phytobacter diazotrophicus* | Pd-PT1 | | CPNLBF_03305 | BAC0563\|acrD\|tr\|Q8ZN77\|Q8ZN77_SALTY | 90.725 | 1035 | 96 | 0 | 1 | 1035 | 1 | 1035 | 0 | 1945 | 99 | BAC0563\|acrD\|tr\|Q8ZN77\|Q8ZN77_SALTY |
| 12388_chromosome | actP/yjcG | *Phytobacter diazotrophicus* | Pd-PT1 | | CPNLBF_04566 | BAC0564\|actP/yjcG\|sp\|P32705\|ACTP_ECOL | 90.71 | 549 | 51 | 0 | 1 | 549 | 1 | 549 | 0 | 1009 | 100 | BAC0564\|actP/yjcG\|sp\|P32705\|ACTP_ECOLI |
| 12388_chromosome | arsB | *Phytobacter diazotrophicus* | Pd-PT1 | | CPNLBF_04032 | BAC0577\|arsB\|sp\|P74985\|ARSB_YEREN | 90.443 | 429 | 41 | 0 | 1 | 429 | 1 | 429 | 0 | 769 | 100 | BAC0577\|arsB\|sp\|P74985\|ARSB_YEREN |
| 12388_chromosome | arsC | *Phytobacter diazotrophicus* | Pd-PT1 | | CPNLBF_01218 | BAC0584\|arsC\|sp\|O50595\|ARSC_ACIMA | 92.199 | 141 | 11 | 0 | 1 | 141 | 1 | 141 | 3,26E-80 | 269 | 100 | BAC0584\|arsC\|sp\|O50595\|ARSC_ACIMA |
| 12388_chromosome | arsC | *Phytobacter diazotrophicus* | Pd-PT1 | | CPNLBF_04033 | BAC0584\|arsC\|sp\|O50595\|ARSC_ACIMA | 83.688 | 141 | 23 | 0 | 1 | 141 | 1 | 141 | 3,01E-75 | 256 | 100 | BAC0584\|arsC\|sp\|O50595\|ARSC_ACIMA |
| 12388_chromosome | arsH | *Phytobacter diazotrophicus* | Pd-PT1 | | CPNLBF_04030 | BAC0034\|arsH\|tr\|E8PS81\|E8PS81_YERPE | 92.241 | 232 | 18 | 0 | 1 | 232 | 1 | 232 | 7,10E-150 | 450 | 100 | BAC0034\|arsH\|tr\|E8PS81\|E8PS81_YERPE |
| 12388_chromosome | arsR | *Phytobacter diazotrophicus* | Pd-PT1 | | CPNLBF_04031 | BAC0588\|arsR\|tr\|P74986\|P74986_YEREN | 82.178 | 101 | 17 | 1 | 1 | 100 | 1 | 101 | 9.43e-59 | 172 | 94 | BAC0588\|arsR\|tr\|P74986\|P74986_YEREN |
| 12388_chromosome | baeR | *Phytobacter diazotrophicus* | Pd-PT1 | | CPNLBF_01122 | BAC0039\|baeR\|sp\|P69228\|BAER_ECOLI | 93.75 | 240 | 15 | 0 | 1 | 240 | 1 | 240 | 7,63E-154 | 461 | 100 | BAC0039\|baeR\|sp\|P69228\|BAER_ECOLI |
| 12388_chromosome | bcr | *Phytobacter diazotrophicus* | Pd-PT1 | | CPNLBF_02410 | BAC0041\|bcr\|sp\|P28246\|BCR_ECOLI | 85.859 | 396 | 56 | 0 | 1 | 396 | 1 | 396 | 0 | 662 | 99 | BAC0041\|bcr\|sp\|P28246\|BCR_ECOLI |
| 12388_chromosome | bhsA/ycfR/com | *Phytobacter diazotrophicus* | Pd-PT1 | | CPNLBF_00606 | BAC0049\|bhsA/ycfR/comC\|sp\|P0AB40\|BHSA | 81.176 | 85 | 16 | 0 | 1 | 85 | 1 | 85 | 2,21E-31 | 141 | 100 | BAC0049\|bhsA/ycfR/comC\|sp\|P0AB40\|BHSA_ |
| 12388_chromosome | copA | *Phytobacter diazotrophicus* | Pd-PT1 | | CPNLBF_01451 | BAC0725\|copA\|sp\|Q59385\|COPA_ECOLI | 85.252 | 834 | 122 | 1 | 1 | 833 | 1 | 834 | 0 | 1394 | 100 | BAC0725\|copA\|sp\|Q59385\|COPA_ECOLI |
| 12388_chromosome | corA | *Phytobacter diazotrophicus* | Pd-PT1 | | CPNLBF_00344 | BAC0641\|corA\|sp\|P0A2R8\|CORA_SALTY | 95.253 | 316 | 15 | 0 | 1 | 316 | 1 | 316 | 0 | 616 | 100 | BAC0641\|corA\|sp\|P0A2R8\|CORA_SALTY |
| 12388_chromosome | corC | *Phytobacter diazotrophicus* | Pd-PT1 | | CPNLBF_00731 | BAC0088\|corC\|sp\|P0A2L3\|CORC_SALTY | 93.836 | 292 | 17 | 1 | 1 | 291 | 1 | 292 | 0 | 529 | 100 | BAC0088\|corC\|sp\|P0A2L3\|CORC_SALTY |
| 12388_chromosome | corD | *Phytobacter diazotrophicus* | Pd-PT1 | | CPNLBF_05145 | BAC0644\|corD\|sp\|Q56017\|APAG_SALTY | 84.8 | 125 | 19 | 0 | 1 | 125 | 1 | 125 | 2.34e-77 | 220 | 100 | BAC0644\|corD\|sp\|Q56017\|APAG_SALTY |
| 12388_chromosome | cpxA | *Phytobacter diazotrophicus* | Pd-PT1 | | CPNLBF_03668 | BAC0532\|cpxA\|tr\|C4WZK5\|C4WZK5_KLEPN | 94.311 | 457 | 26 | 0 | 1 | 457 | 1 | 457 | 0 | 820 | 100 | BAC0532\|cpxA\|tr\|C4WZK5\|C4WZK5_KLEPN |
| 12388_chromosome | cpxR | *Phytobacter diazotrophicus* | Pd-PT1 | | CPNLBF_03667 | BAC0533\|cpxR\|tr\|C4WZK6\|C4WZK6_KLEPN | 96.121 | 232 | 9 | 0 | 1 | 232 | 1 | 232 | 4.62e-155 | 425 | 100 | BAC0533\|cpxR\|tr\|C4WZK6\|C4WZK6_KLEPN |
| 12388_chromosome | cueR/ybbI | *Phytobacter diazotrophicus* | Pd-PT1 | | CPNLBF_01409 | BAC0105\|cueR/ybbI\|sp\|P0A9G4\|CUER_ECC | 84.328 | 134 | 21 | 0 | 1 | 134 | 1 | 134 | 2.71e-86 | 243 | 97 | BAC0105\|cueR/ybbI\|sp\|P0A9G4\|CUER_ECO |
| 12388_chromosome | cutA | *Phytobacter diazotrophicus* | Pd-PT1 | | CPNLBF_05454 | BAC0113\|cutA\|sp\|P69488\|CUTA_ECOLI | 80.392 | 102 | 20 | 0 | 6 | 107 | 11 | 112 | 8.94e-61 | 177 | 95 | BAC0113\|cutA\|sp\|P69488\|CUTA_ECOLI |
| 12388_chromosome | cutE/lnt | *Phytobacter diazotrophicus* | Pd-PT1 | | CPNLBF_00732 | BAC0115\|cutE/lnt\|sp\|P23930\|LNT_ECOLI | 83.398 | 512 | 85 | 0 | 1 | 512 | 1 | 512 | 0 | 882 | 100 | BAC0115\|cutE/lnt\|sp\|P23930\|LNT_ECOLI |
| 12388_chromosome | dsbA | *Phytobacter diazotrophicus* | Pd-PT1 | | CPNLBF_03728 | BAC0136\|dsbA\|sp\|P0AEG4\|DSBA_ECOLI | 80.769 | 208 | 39 | 1 | 1 | 207 | 1 | 208 | 3,51E-114 | 360 | 100 | BAC0136\|dsbA\|sp\|P0AEG4\|DSBA_ECOLI |
| 12388_chromosome | dsbB | *Phytobacter diazotrophicus* | Pd-PT1 | | CPNLBF_00454 | BAC0137\|dsbB\|sp\|P0A6M2\|DSBB_ECOLI | 82.955 | 176 | 30 | 0 | 1 | 176 | 1 | 176 | 1.18e-112 | 313 | 100 | BAC0137\|dsbB\|sp\|P0A6M2\|DSBB_ECOLI |
| 12388_chromosome | dsbC | *Phytobacter diazotrophicus* | Pd-PT1 | | CPNLBF_04412 | BAC0138\|dsbC\|sp\|P0AEG6\|DSBC_ECOLI | 82.278 | 237 | 41 | 1 | 1 | 237 | 1 | 236 | 5,42E-135 | 412 | 100 | BAC0138\|dsbC\|sp\|P0AEG6\|DSBC_ECOLI |
| 12388_chromosome | emmdR | *Phytobacter diazotrophicus* | Pd-PT1 | | CPNLBF_05245 | BAC0146\|emmdR\|tr\|D5CJ69\|D5CJ69_ENTC | 89.542 | 459 | 48 | 0 | 1 | 459 | 1 | 459 | 0 | 825 | 99 | BAC0146\|emmdR\|tr\|D5CJ69\|D5CJ69_ENTCC |
| 12388_chromosome | emrA | *Phytobacter diazotrophicus* | Pd-PT1 | | CPNLBF_04487 | BAC0147\|emrA\|sp\|P27303\|EMRA_ECOLI | 83.077 | 390 | 66 | 0 | 1 | 390 | 1 | 390 | 0 | 659 | 100 | BAC0147\|emrA\|sp\|P27303\|EMRA_ECOLI |
| 12388_chromosome | emrB | *Phytobacter diazotrophicus* | Pd-PT1 | | CPNLBF_04486 | BAC0148\|emrB\|sp\|P0AEJ0\|EMRB_ECOLI | 94.024 | 502 | 30 | 0 | 1 | 502 | 1 | 502 | 0 | 939 | 98 | BAC0148\|emrB\|sp\|P0AEJ0\|EMRB_ECOLI |
| 12388_chromosome | emrD | *Phytobacter diazotrophicus* | Pd-PT1 | | CPNLBF_02175 | BAC0149\|emrD\|sp\|P31442\|EMRD_ECOLI | 82.308 | 390 | 69 | 0 | 1 | 390 | 1 | 390 | 0 | 566 | 94 | BAC0149\|emrD\|sp\|P31442\|EMRD_ECOLI |
| 12388_chromosome | emrR | *Phytobacter diazotrophicus* | Pd-PT1 | | CPNLBF_04488 | BAC0559\|emrR\|sp\|P0ACR9\|MPRA_ECOLI | 91.429 | 175 | 15 | 0 | 1 | 175 | 1 | 175 | 1,52E-105 | 335 | 99 | BAC0559\|emrR\|sp\|P0ACR9\|MPRA_ECOLI |
| 12388_chromosome | fabI | *Phytobacter diazotrophicus* | Pd-PT1 | | CPNLBF_00267 | BAC0156\|fabI\|sp\|P0AEK4\|FABI_ECOLI | 93.893 | 262 | 16 | 0 | 1 | 262 | 1 | 262 | 0 | 510 | 100 | BAC0156\|fabI\|sp\|P0AEK4\|FABI_ECOLI |
| 12388_chromosome | fieF/yiip | *Phytobacter diazotrophicus* | Pd-PT1 | | CPNLBF_03665 | BAC0167\|fieF/yiip\|sp\|P69380\|FIEF_ECOLI | 88.356 | 292 | 34 | 0 | 1 | 292 | 1 | 292 | 0 | 516 | 99 | BAC0167\|fieF/yiip\|sp\|P69380\|FIEF_ECOLI |
| 12388_chromosome | glpF | *Phytobacter diazotrophicus* | Pd-PT1 | | CPNLBF_03652 | BAC0181\|glpF\|sp\|P0AER0\|GLPF_ECOLI | 89.362 | 282 | 29 | 1 | 1 | 282 | 1 | 281 | 0 | 515 | 100 | BAC0181\|glpF\|sp\|P0AER0\|GLPF_ECOLI |
| 12388_chromosome | ibpA | *Phytobacter diazotrophicus* | Pd-PT1 | | CPNLBF_02165 | BAC0194\|ibpA\|sp\|P0C054\|IBPA_ECOLI | 94.161 | 137 | 8 | 0 | 1 | 137 | 1 | 137 | 9,34E-80 | 265 | 100 | BAC0194\|ibpA\|sp\|P0C054\|IBPA_ECOLI |
| 12388_chromosome | ibpB | *Phytobacter diazotrophicus* | Pd-PT1 | | CPNLBF_02166 | BAC0195\|ibpB\|sp\|P0C058\|IBPB_ECOLI | 80.986 | 142 | 27 | 0 | 1 | 142 | 1 | 142 | 2,54E-70 | 244 | 100 | BAC0195\|ibpB\|sp\|P0C058\|IBPB_ECOLI |
| 12388_chromosome | iclR | *Phytobacter diazotrophicus* | Pd-PT1 | | CPNLBF_04638 | BAC0196\|iclR\|sp\|P16528\|ICLR_ECOLI | 87.591 | 274 | 34 | 0 | 1 | 274 | 1 | 274 | 0 | 497 | 99 | BAC0196\|iclR\|sp\|P16528\|ICLR_ECOLI |
| 12388_chromosome | kexD | *Phytobacter diazotrophicus* | Pd-PT1 | | CPNLBF_00117 | BAC0492\|kexD\|tr\|A6TA71\|A6TA71_KLEP7 | 85.921 | 1037 | 146 | 0 | 1 | 1037 | 1 | 1037 | 0 | 1835 | 99 | BAC0492\|kexD\|tr\|A6TA71\|A6TA71_KLEP7 |
| 12388_chromosome | kpnE | *Phytobacter diazotrophicus* | Pd-PT1 | | CPNLBF_01238 | BAC0476\|kpnE\|tr\|C4X7Z3\|C4X7Z3_KLEPN | 81.667 | 120 | 22 | 0 | 1 | 120 | 1 | 120 | 1.63e-65 | 189 | 100 | BAC0476\|kpnE\|tr\|C4X7Z3\|C4X7Z3_KLEPN |
| 12388_chromosome | kpnF | *Phytobacter diazotrophicus* | Pd-PT1 | | CPNLBF_01239 | BAC0477\|kpnF\|tr\|C4X7Z4\|C4X7Z4_KLEPN | 83.486 | 109 | 18 | 0 | 1 | 109 | 1 | 109 | 6.4e-63 | 182 | 100 | BAC0477\|kpnF\|tr\|C4X7Z4\|C4X7Z4_KLEPN |
| 12388_chromosome | kpnO | *Phytobacter diazotrophicus* | Pd-PT1 | | CPNLBF_02391 | BAC0529\|kpnO\|tr\|C4XBC3\|C4XBC3_KLEPN | 82.4 | 375 | 54 | 3 | 1 | 373 | 1 | 365 | 0 | 606 | 100 | BAC0529\|kpnO\|tr\|C4XBC3\|C4XBC3_KLEPN |
| 12388_chromosome | marA | *Phytobacter diazotrophicus* | Pd-PT1 | | CPNLBF_03095 | BAC0560\|marA\|sp\|P0ACH5\|MARA_ECOLI | 92.126 | 127 | 10 | 0 | 1 | 127 | 1 | 127 | 2,63E-71 | 245 | 100 | BAC0560\|marA\|sp\|P0ACH5\|MARA_ECOLI |
| 12388_chromosome | marR | *Phytobacter diazotrophicus* | Pd-PT1 | | CPNLBF_03096 | BAC0561\|marR\|sp\|P27245\|MARR_ECOLI | 86.806 | 144 | 19 | 0 | 11 | 154 | 1 | 144 | 8.17e-94 | 263 | 94 | BAC0561\|marR\|sp\|P27245\|MARR_ECOLI |
| 12388_chromosome | mdfA/cmr | *Phytobacter diazotrophicus* | Pd-PT1 | | CPNLBF_01991 | BAC0208\|mdfA/cmr\|sp\|P0AEY8\|MDFA_ECO | 87.286 | 409 | 52 | 0 | 1 | 409 | 1 | 409 | 0 | 716 | 99 | BAC0208\|mdfA/cmr\|sp\|P0AEY8\|MDFA_ECOL |
| 12388_chromosome | mdtB/yegN | *Phytobacter diazotrophicus* | Pd-PT1 | | CPNLBF_01118 | BAC0211\|mdtB/yegN\|sp\|P76398\|MDTB_ECC | 90.192 | 1040 | 102 | 0 | 1 | 1040 | 1 | 1040 | 0 | 1837 | 100 | BAC0211\|mdtB/yegN\|sp\|P76398\|MDTB_ECO |
| 12388_chromosome | mdtC/yegO | *Phytobacter diazotrophicus* | Pd-PT1 | | CPNLBF_01119 | BAC0212\|mdtC/yegO\|sp\|P76399\|MDTC_EC | 89.561 | 1025 | 107 | 0 | 1 | 1025 | 1 | 1025 | 0 | 1819 | 100 | BAC0212\|mdtC/yegO\|sp\|P76399\|MDTC_ECO |
| 12388_chromosome | mdtG/yceE | *Phytobacter diazotrophicus* | Pd-PT1 | | CPNLBF_00543 | BAC0215\|mdtG/yceE\|sp\|P25744\|MDTG_EC | 83.168 | 404 | 68 | 0 | 2 | 405 | 5 | 408 | 0 | 660 | 99 | BAC0215\|mdtG/yceE\|sp\|P25744\|MDTG_ECO |
| 12388_chromosome | mdtK/ydhE | *Phytobacter diazotrophicus* | Pd-PT1 | | CPNLBF_02526 | BAC0218\|mdtK/ydhE\|sp\|P37340\|MDTK_ECC | 89.278 | 457 | 49 | 0 | 1 | 457 | 1 | 457 | 0 | 814 | 100 | BAC0218\|mdtK/ydhE\|sp\|P37340\|MDTK_ECO |

| | | | | | | | | | | | | | | | | | | |
|---|---|---|---|---|---|---|---|---|---|---|---|---|---|---|---|---|---|---|
| 12388_chromosome | mgtA | *Phytobacter diazotrophicus* | Pd-PT1 | | CPNLBF_01569 | BAC0087\|mgtA\|sp\|P0ABB8\|ATMA_ECOLI | 85.128 | 901 | 131 | 1 | 1 | 901 | 1 | 898 | 0 | 1600 | 100 | BAC0087\|mgtA\|sp\|P0ABB8\|ATMA_ECOLI |
| 12388_chromosome | mntH/yfeP | *Phytobacter diazotrophicus* | Pd-PT1 | | CPNLBF_01322 | BAC0251\|mntH/yfeP\|sp\|P0A769\|MNTH_ECO | 90.291 | 412 | 40 | 0 | 1 | 412 | 1 | 412 | 0 | 731 | 100 | BAC0251\|mntH/yfeP\|sp\|P0A769\|MNTH_ECOL |
| 12388_chromosome | mntP/yebN | *Phytobacter diazotrophicus* | Pd-PT1 | | CPNLBF_03833 | BAC0252\|mntP/yebN\|sp\|P76264\|MNTP_ECO | 82.796 | 186 | 32 | 0 | 1 | 186 | 1 | 186 | 2.72e-113 | 316 | 99 | BAC0252\|mntP/yebN\|sp\|P76264\|MNTP_ECO |
| 12388_chromosome | mntR | *Phytobacter diazotrophicus* | Pd-PT1 | | CPNLBF_04324 | BAC0253\|mntR\|sp\|P0A9F1\|MNTR_ECOLI | 89.542 | 153 | 15 | 1 | 1 | 152 | 1 | 153 | 6,73E-81 | 269 | 97 | BAC0253\|mntR\|sp\|P0A9F1\|MNTR_ECOLI |
| 12388_chromosome | modA | *Phytobacter diazotrophicus* | Pd-PT1 | | CPNLBF_04266 | BAC0609\|modA\|sp\|P37329\|MODA_ECOLI | 83.529 | 255 | 42 | 0 | 1 | 255 | 1 | 255 | 6.3e-160 | 439 | 99 | BAC0609\|modA\|sp\|P37329\|MODA_ECOLI |
| 12388_chromosome | modB | *Phytobacter diazotrophicus* | Pd-PT1 | | CPNLBF_04267 | BAC0610\|modB\|sp\|P0AF01\|MODB_ECOLI | 91.703 | 229 | 19 | 0 | 1 | 229 | 1 | 229 | 1.23e-140 | 388 | 100 | BAC0610\|modB\|sp\|P0AF01\|MODB_ECOLI |
| 12388_chromosome | modC | *Phytobacter diazotrophicus* | Pd-PT1 | | CPNLBF_04268 | BAC0611\|modC\|sp\|P09833\|MODC_ECOLI | 85.795 | 352 | 50 | 0 | 1 | 352 | 1 | 352 | 0 | 583 | 100 | BAC0611\|modC\|sp\|P09833\|MODC_ECOLI |
| 12388_chromosome | modE | *Phytobacter diazotrophicus* | Pd-PT1 | | CPNLBF_04263 | BAC0608\|modE\|sp\|P0A9G8\|MODE_ECOLI | 82.061 | 262 | 47 | 0 | 1 | 262 | 1 | 262 | 1.69e-141 | 393 | 100 | BAC0608\|modE\|sp\|P0A9G8\|MODE_ECOLI |
| 12388_chromosome | nfsA | *Phytobacter diazotrophicus* | Pd-PT1 | | CPNLBF_02007 | BAC0540\|nfsA\|sp\|P17117\|NFSA_ECOLI | 81.667 | 240 | 44 | 0 | 1 | 240 | 1 | 240 | 3,13E-128 | 398 | 100 | BAC0540\|nfsA\|sp\|P17117\|NFSA_ECOLI |
| 12388_chromosome | nikA | *Phytobacter diazotrophicus* | Pd-PT1 | | CPNLBF_01917 | BAC0270\|nikA\|sp\|P33590\|NIKA_ECOLI | 80.88 | 523 | 100 | 0 | 1 | 523 | 2 | 524 | 0 | 899 | 100 | BAC0270\|nikA\|sp\|P33590\|NIKA_ECOLI |
| 12388_chromosome | nikB | *Phytobacter diazotrophicus* | Pd-PT1 | | CPNLBF_01918 | BAC0271\|nikB\|sp\|P33591\|NIKB_ECOLI | 84.076 | 314 | 50 | 0 | 1 | 314 | 1 | 314 | 0 | 548 | 100 | BAC0271\|nikB\|sp\|P33591\|NIKB_ECOLI |
| 12388_chromosome | nikC | *Phytobacter diazotrophicus* | Pd-PT1 | | CPNLBF_01919 | BAC0272\|nikC\|sp\|P0AFA9\|NIKC_ECOLI | 84.477 | 277 | 43 | 0 | 1 | 277 | 1 | 277 | 5.59e-163 | 449 | 100 | BAC0272\|nikC\|sp\|P0AFA9\|NIKC_ECOLI |
| 12388_chromosome | nikR | *Phytobacter diazotrophicus* | Pd-PT1 | | CPNLBF_01922 | BAC0275\|nikR\|sp\|P0A6Z6\|NIKR_ECOLI | 81.818 | 132 | 24 | 0 | 1 | 132 | 1 | 132 | 2.55e-68 | 198 | 89 | BAC0275\|nikR\|sp\|P0A6Z6\|NIKR_ECOLI |
| 12388_chromosome | oqxA | *Phytobacter diazotrophicus* | Pd-PT1 | | CPNLBF_04207 | BAC0294\|oqxA\|tr\|Q69HW3\|Q69HW3_ECOL | 90.537 | 391 | 37 | 0 | 1 | 391 | 1 | 391 | 0 | 684 | 100 | BAC0294\|oqxA\|tr\|Q69HW3\|Q69HW3_ECOLX |
| 12388_chromosome | oqxB | *Phytobacter diazotrophicus* | Pd-PT1 | | CPNLBF_04206 | BAC0295\|oqxB\|tr\|Q69HW2\|Q69HW2_ECOL | 96.952 | 1050 | 32 | 0 | 1 | 1050 | 1 | 1050 | 0 | 2056 | 100 | BAC0295\|oqxB\|tr\|Q69HW2\|Q69HW2_ECOLX |
| 12388_chromosome | ostA/lptD | *Phytobacter diazotrophicus* | Pd-PT1 | | CPNLBF_05141 | BAC0296\|ostA/lptD\|sp\|P31554\|LPTD_ECOLI | 82.398 | 784 | 134 | 3 | 9 | 788 | 1 | 784 | 0 | 1366 | 99 | BAC0296\|ostA/lptD\|sp\|P31554\|LPTD_ECOLI |
| 12388_chromosome | oxyRkp | *Phytobacter diazotrophicus* | Pd-PT1 | | CPNLBF_03614 | BAC0536\|oxyRkp\|tr\|C4WZN6\|C4WZN6_KLE | 97.705 | 305 | 7 | 0 | 1 | 305 | 1 | 305 | 0 | 611 | 100 | BAC0536\|oxyRkp\|tr\|C4WZN6\|C4WZN6_KLEP |
| 12388_chromosome | pcoA | *Phytobacter diazotrophicus* | Pd-PT1 | | CPNLBF_01345 | BAC0303\|pcoA\|sp\|Q47452\|PCOA_ECOLX | 100 | 605 | 0 | 0 | 1 | 605 | 1 | 605 | 0 | 1255 | 100 | BAC0303\|pcoA\|sp\|Q47452\|PCOA_ECOLX |
| 12388_chromosome | pcoB | *Phytobacter diazotrophicus* | Pd-PT1 | | CPNLBF_01346 | BAC0304\|pcoB\|sp\|Q47453\|PCOB_ECOLX | 100 | 296 | 0 | 0 | 3 | 298 | 1 | 296 | 0 | 609 | 99 | BAC0304\|pcoB\|sp\|Q47453\|PCOB_ECOLX |
| 12388_chromosome | pcoC | *Phytobacter diazotrophicus* | Pd-PT1 | | CPNLBF_01347 | BAC0305\|pcoC\|sp\|Q47454\|PCOC_ECOLX | 100 | 126 | 0 | 0 | 1 | 126 | 1 | 126 | 1,04E-75 | 256 | 100 | BAC0305\|pcoC\|sp\|Q47454\|PCOC_ECOLX |
| 12388_chromosome | pcoD | *Phytobacter diazotrophicus* | Pd-PT1 | | CPNLBF_01348 | BAC0306\|pcoD\|sp\|Q47455\|PCOD_ECOLX | 99.676 | 309 | 1 | 0 | 1 | 309 | 1 | 309 | 0 | 611 | 100 | BAC0306\|pcoD\|sp\|Q47455\|PCOD_ECOLX |
| 12388_chromosome | pcoE | *Phytobacter diazotrophicus* | Pd-PT1 | | CPNLBF_01351 | BAC0307\|pcoE\|sp\|Q47459\|PCOE_ECOLX | 90.972 | 144 | 13 | 0 | 1 | 144 | 1 | 144 | 1.94e-83 | 237 | 100 | BAC0307\|pcoE\|sp\|Q47459\|PCOE_ECOLX |
| 12388_chromosome | pcoR | *Phytobacter diazotrophicus* | Pd-PT1 | | CPNLBF_01349 | BAC0308\|pcoR\|sp\|Q47456\|PCOR_ECOLX | 99.558 | 226 | 1 | 0 | 1 | 226 | 1 | 226 | 4.31e-167 | 455 | 100 | BAC0308\|pcoR\|sp\|Q47456\|PCOR_ECOLX |
| 12388_chromosome | pcoS | *Phytobacter diazotrophicus* | Pd-PT1 | | CPNLBF_01350 | BAC0309\|pcoS\|sp\|Q47457\|PCOS_ECOLX | 98.712 | 466 | 6 | 0 | 1 | 466 | 1 | 466 | 0 | 945 | 100 | BAC0309\|pcoS\|sp\|Q47457\|PCOS_ECOLX |
| 12388_chromosome | phoB | *Phytobacter diazotrophicus* | Pd-PT1 | | CPNLBF_00624 | BAC0530\|phoB\|tr\|C4X6T6\|C4X6T6_KLEPN | 90.991 | 222 | 20 | 0 | 1 | 222 | 15 | 236 | 3,26E-136 | 417 | 99 | BAC0530\|phoB\|tr\|C4X6T6\|C4X6T6_KLEPN |
| 12388_chromosome | phoR | *Phytobacter diazotrophicus* | Pd-PT1 | | CPNLBF_00623 | BAC0531\|phoR\|tr\|C4X6T5\|C4X6T5_KLEPN | 81.59 | 478 | 87 | 1 | 1 | 477 | 5 | 482 | 0 | 827 | 99 | BAC0531\|phoR\|tr\|C4X6T5\|C4X6T5_KLEPN |
| 12388_chromosome | pitA | *Phytobacter diazotrophicus* | Pd-PT1 | | CPNLBF_03175 | BAC0312\|pitA\|sp\|P0AFJ7\|PITA_ECOLI | 85.972 | 499 | 69 | 1 | 1 | 498 | 1 | 499 | 0 | 844 | 100 | BAC0312\|pitA\|sp\|P0AFJ7\|PITA_ECOLI |
| 12388_chromosome | pstA | *Phytobacter diazotrophicus* | Pd-PT1 | | CPNLBF_02135 | BAC0315\|pstA\|sp\|P07654\|PSTA_ECOLI | 91.525 | 295 | 25 | 0 | 1 | 295 | 1 | 295 | 0 | 544 | 100 | BAC0315\|pstA\|sp\|P07654\|PSTA_ECOLI |
| 12388_chromosome | pstB | *Phytobacter diazotrophicus* | Pd-PT1 | | CPNLBF_02136 | BAC0316\|pstB\|sp\|P0AAH0\|PSTB_ECOLI | 97.276 | 257 | 7 | 0 | 1 | 257 | 1 | 257 | 0 | 526 | 100 | BAC0316\|pstB\|sp\|P0AAH0\|PSTB_ECOLI |
| 12388_chromosome | pstC | *Phytobacter diazotrophicus* | Pd-PT1 | | CPNLBF_02134 | BAC0317\|pstC\|sp\|P0AGH8\|PSTC_ECOLI | 94.984 | 319 | 16 | 0 | 1 | 319 | 1 | 319 | 0 | 594 | 100 | BAC0317\|pstC\|sp\|P0AGH8\|PSTC_ECOLI |
| 12388_chromosome | pstS | *Phytobacter diazotrophicus* | Pd-PT1 | | CPNLBF_02133 | BAC0318\|pstS\|sp\|P0AG82\|PSTS_ECOLI | 87.861 | 346 | 42 | 0 | 1 | 346 | 1 | 346 | 0 | 602 | 100 | BAC0318\|pstS\|sp\|P0AG82\|PSTS_ECOLI |
| 12388_chromosome | rcnR/yohL | *Phytobacter diazotrophicus* | Pd-PT1 | | CPNLBF_03415 | BAC0332\|rcnR/yohL\|sp\|P64530\|RCNR_ECO | 87.778 | 90 | 11 | 0 | 1 | 90 | 1 | 90 | 2,23E-39 | 161 | 100 | BAC0332\|rcnR/yohL\|sp\|P64530\|RCNR_ECOL |
| 12388_chromosome | robA | *Phytobacter diazotrophicus* | Pd-PT1 | | CPNLBF_05217 | BAC0334\|robA\|sp\|P0ACI0\|ROB_ECOLI | 81.315 | 289 | 54 | 0 | 1 | 289 | 1 | 289 | 2,26E-164 | 494 | 100 | BAC0334\|robA\|sp\|P0ACI0\|ROB_ECOLI |
| 12388_chromosome | rpoS | *Phytobacter diazotrophicus* | Pd-PT1 | | CPNLBF_03207 | BAC0335\|rpoS\|sp\|P35540\|RPOS_SHIFL | 98.788 | 330 | 4 | 0 | 1 | 330 | 1 | 330 | 0 | 652 | 100 | BAC0335\|rpoS\|sp\|P35540\|RPOS_SHIFL |
| 12388_chromosome | silA | *Phytobacter diazotrophicus* | Pd-PT1 | | CPNLBF_01338 | BAC0341\|silA\|sp\|Q9ZHC9\|SILA_SALTM | 99.332 | 1048 | 7 | 0 | 1 | 1048 | 1 | 1048 | 0 | 2106 | 100 | BAC0341\|silA\|sp\|Q9ZHC9\|SILA_SALTM |
| 12388_chromosome | silB | *Phytobacter diazotrophicus* | Pd-PT1 | | CPNLBF_01337 | BAC0342\|silB\|sp\|Q9ZHD0\|SILB_SALTM | 96.279 | 430 | 16 | 0 | 1 | 430 | 1 | 430 | 0 | 858 | 100 | BAC0342\|silB\|sp\|Q9ZHD0\|SILB_SALTM |
| 12388_chromosome | silC | *Phytobacter diazotrophicus* | Pd-PT1 | | CPNLBF_01335 | BAC0343\|silC\|sp\|Q9ZHD2\|SILC_SALTM | 96.746 | 461 | 15 | 0 | 1 | 461 | 1 | 461 | 0 | 908 | 100 | BAC0343\|silC\|sp\|Q9ZHD2\|SILC_SALTM |
| 12388_chromosome | silE | *Phytobacter diazotrophicus* | Pd-PT1 | | CPNLBF_01332 | BAC0344\|silE\|sp\|Q9Z4N3\|SILE_SALTM | 80.42 | 143 | 28 | 0 | 1 | 143 | 1 | 143 | 1.19e-84 | 239 | 100 | BAC0344\|silE\|sp\|Q9Z4N3\|SILE_SALTM |
| 12388_chromosome | silF | *Phytobacter diazotrophicus* | Pd-PT1 | | CPNLBF_01336 | tr\|R4WBT7\|R4WBT7_KLEPN | 97.436 | 117 | 3 | 0 | 1 | 117 | 1 | 117 | 1.37e-82 | 232 | 100 | tr\|R4WBT7\|R4WBT7_KLEPN |
| 12388_chromosome | silP | *Phytobacter diazotrophicus* | Pd-PT1 | | CPNLBF_01340 | BAC0346\|silP\|sp\|Q9ZHC7\|SILP_SALTM | 98.157 | 814 | 14 | 1 | 1 | 813 | 11 | 824 | 0 | 1625 | 100 | BAC0346\|silP\|sp\|Q9ZHC7\|SILP_SALTM |
| 12388_chromosome | silR | *Phytobacter diazotrophicus* | Pd-PT1 | | CPNLBF_01334 | BAC0347\|silR\|sp\|Q9ZHD3\|SILR_SALTM | 92.982 | 228 | 14 | 2 | 1 | 226 | 1 | 228 | 1,07E-136 | 419 | 100 | BAC0347\|silR\|sp\|Q9ZHD3\|SILR_SALTM |
| 12388_chromosome | silS | *Phytobacter diazotrophicus* | Pd-PT1 | | CPNLBF_01333 | BAC0348\|silS\|sp\|Q9ZHD4\|SILS_SALTM | 92.713 | 494 | 32 | 3 | 1 | 490 | 1 | 494 | 0 | 922 | 99 | BAC0348\|silS\|sp\|Q9ZHD4\|SILS_SALTM |
| 12388_chromosome | smdA | *Phytobacter diazotrophicus* | Pd-PT1 | | CPNLBF_00872 | BAC0353\|smdA\|tr\|A7VN01\|A7VN01_SERMA | 81.261 | 587 | 110 | 0 | 1 | 587 | 1 | 587 | 0 | 951 | 100 | BAC0353\|smdA\|tr\|A7VN01\|A7VN01_SERMA |
| 12388_chromosome | sodA | *Phytobacter diazotrophicus* | Pd-PT1 | | CPNLBF_03672 | BAC0368\|sodA\|sp\|P00448\|SODM_ECOLI | 97.087 | 206 | 6 | 0 | 1 | 206 | 1 | 206 | 1,32E-136 | 417 | 100 | BAC0368\|sodA\|sp\|P00448\|SODM_ECOLI |
| 12388_chromosome | sodB | *Phytobacter diazotrophicus* | Pd-PT1 | | CPNLBF_02537 | BAC0707\|sodB\|sp\|P0AGD3\|SODF_ECOLI | 90.674 | 193 | 18 | 0 | 1 | 193 | 1 | 193 | 2,05E-117 | 367 | 100 | BAC0707\|sodB\|sp\|P0AGD3\|SODF_ECOLI |
| 12388_chromosome | soxR | *Phytobacter diazotrophicus* | Pd-PT1 | | CPNLBF_04576 | BAC0370\|soxR\|sp\|P0ACS2\|SOXR_ECOLI | 88.816 | 152 | 17 | 0 | 1 | 152 | 1 | 152 | 7,89E-86 | 281 | 100 | BAC0370\|soxR\|sp\|P0ACS2\|SOXR_ECOLI |
| 12388_chromosome | soxS | *Phytobacter diazotrophicus* | Pd-PT1 | | CPNLBF_04577 | BAC0371\|soxS\|sp\|P0A9E2\|SOXS_ECOLI | 90.476 | 105 | 10 | 0 | 1 | 105 | 1 | 105 | 3.8e-69 | 197 | 98 | BAC0371\|soxS\|sp\|P0A9E2\|SOXS_ECOLI |
| 12388_chromosome | sugE | *Phytobacter diazotrophicus* | Pd-PT1 | | CPNLBF_05469 | BAC0378\|sugE\|sp\|P69937\|SUGE_ECOLI | 87.5 | 104 | 13 | 0 | 1 | 104 | 1 | 104 | 3.32e-59 | 172 | 99 | BAC0378\|sugE\|sp\|P69937\|SUGE_ECOLI |
| 12388_chromosome | tolC | *Phytobacter diazotrophicus* | Pd-PT1 | | CPNLBF_02852 | BAC0393\|tolC\|sp\|P02930\|TOLC_ECOLI | 86.57 | 484 | 61 | 2 | 1 | 480 | 1 | 484 | 0 | 825 | 99 | BAC0393\|tolC\|sp\|P02930\|TOLC_ECOLI |
| 12388_chromosome | ychH | *Phytobacter diazotrophicus* | Pd-PT1 | | CPNLBF_04026 | BAC0434\|ychH\|sp\|P0AB49\|YCHH_ECOLI | 88.043 | 92 | 10 | 1 | 1 | 91 | 1 | 92 | 9,57E-32 | 140 | 100 | BAC0434\|ychH\|sp\|P0AB49\|YCHH_ECOLI |
| 12388_chromosome | yieF | *Phytobacter diazotrophicus* | Pd-PT1 | | CPNLBF_02143 | BAC0541\|yieF\|sp\|P0AGE6\|YIEF_ECOLI | 86.631 | 187 | 25 | 0 | 1 | 187 | 1 | 187 | 2.32e-122 | 338 | 99 | BAC0541\|yieF\|sp\|P0AGE6\|YIEF_ECOLI |
| 12388_chromosome | zntR/yhdM | *Phytobacter diazotrophicus* | Pd-PT1 | | CPNLBF_05377 | BAC0462\|zntR/yhdM\|sp\|P0ACS5\|ZNTR_ECO | 86.861 | 137 | 18 | 0 | 1 | 137 | 1 | 137 | 9.85e-90 | 252 | 99 | BAC0462\|zntR/yhdM\|sp\|P0ACS5\|ZNTR_ECO |
| 12388_chromosome | znuB/yebI | *Phytobacter diazotrophicus* | Pd-PT1 | | CPNLBF_03878 | BAC0464\|znuB/yebI\|sp\|P39832\|ZNUB_ECOL | 93.103 | 261 | 18 | 0 | 1 | 261 | 1 | 261 | 2,35E-158 | 476 | 100 | BAC0464\|znuB/yebI\|sp\|P39832\|ZNUB_ECOLI |
| 12388_chromosome | znuC/yebM | *Phytobacter diazotrophicus* | Pd-PT1 | | CPNLBF_03877 | BAC0465\|znuC/yebM\|sp\|P0A9X1\|ZNUC_EC | 88 | 250 | 30 | 0 | 1 | 250 | 1 | 250 | 2,53E-148 | 450 | 99 | BAC0465\|znuC/yebM\|sp\|P0A9X1\|ZNUC_ECO |
| 12388_chromosome | zraR/hydH | *Phytobacter diazotrophicus* | Pd-PT1 | | CPNLBF_01533 | BAC0467\|zraR/hydH\|sp\|P14375\|ZRAR_ECO | 83.296 | 443 | 72 | 1 | 1 | 443 | 1 | 441 | 0 | 745 | 100 | BAC0467\|zraR/hydH\|sp\|P14375\|ZRAR_ECOL |
| 12388_chromosome | zupT/ygiE | *Phytobacter diazotrophicus* | Pd-PT1 | | CPNLBF_02848 | BAC0469\|zupT/ygiE\|sp\|P0A8H3\|ZUPT_ECO | 88.803 | 259 | 27 | 1 | 1 | 259 | 1 | 257 | 9,00E-142 | 431 | 100 | BAC0469\|zupT/ygiE\|sp\|P0A8H3\|ZUPT_ECOL |
| 12388_chromosome | zur/yjbK | *Phytobacter diazotrophicus* | Pd-PT1 | | CPNLBF_04597 | BAC0470\|zur/yjbK\|sp\|P0AC51\|ZUR_ECOLI | 88.304 | 171 | 20 | 0 | 1 | 171 | 1 | 171 | 2.17e-114 | 317 | 100 | BAC0470\|zur/yjbK\|sp\|P0AC51\|ZUR_ECOLI |
| 12383_plasmid_1 | merA | *Phytobacter diazotrophicus* | Pd-PT1 | 1 | GGMFPJ_0007 | sp\|P94702\|MERA_ENTAG | 99.465 | 561 | 3 | 0 | 1 | 561 | 1 | 561 | 0 | 1131 | 100 | sp\|P94702\|MERA_ENTAG |
| 12383_plasmid_1 | merC | *Phytobacter diazotrophicus* | Pd-PT1 | 1 | GGMFPJ_0008 | BAC0664\|merC\|tr\|O66048\|O66048_PSEST | 80.142 | 141 | 28 | 0 | 1 | 141 | 1 | 141 | 2,01E-63 | 226 | 100 | BAC0664\|merC\|tr\|O66048\|O66048_PSEST |
| 12383_plasmid_1 | merD | *Phytobacter diazotrophicus* | Pd-PT1 | 1 | GGMFPJ_0006 | sp\|P0A2Q7\|MERD_ENTAG | 100 | 121 | 0 | 0 | 1 | 121 | 1 | 121 | 1.72e-83 | 235 | 100 | sp\|P0A2Q7\|MERD_ENTAG |
| 12383_plasmid_1 | merE | *Phytobacter diazotrophicus* | Pd-PT1 | 1 | GGMFPJ_0005 | BAC0672\|merE\|tr\|Q79BE4\|Q79BE4_PSEST | 96.154 | 78 | 3 | 0 | 1 | 78 | 1 | 78 | 2,00E-51 | 150 | 100 | BAC0672\|merE\|tr\|Q79BE4\|Q79BE4_PSEST |
| 12383_plasmid_1 | merP | *Phytobacter diazotrophicus* | Pd-PT1 | 1 | GGMFPJ_0009 | sp\|P0A218\|MERP_ENTCL | 100 | 91 | 0 | 0 | 1 | 91 | 1 | 91 | 9,90E-49 | 182 | 100 | sp\|P0A218\|MERP_ENTCL |
| 12383_plasmid_1 | merR | *Phytobacter diazotrophicus* | Pd-PT1 | 1 | GGMFPJ_0011 | BAC0689\|merR\|tr\|Q934S8\|Q934S8_THIFE | 88.742 | 151 | 17 | 0 | 1 | 151 | 1 | 151 | 1.76e-98 | 275 | 100 | BAC0689\|merR\|tr\|Q934S8\|Q934S8_THIFE |
| 12383_plasmid_1 | merT | *Phytobacter diazotrophicus* | Pd-PT1 | 1 | GGMFPJ_0010 | sp\|P94700\|MERT_ENTAG | 100 | 120 | 0 | 0 | 2 | 121 | 7 | 126 | 2.75e-84 | 237 | 99 | sp\|P94700\|MERT_ENTAG |
| 13643_chromosome | acrA | *Phytobacter diazotrophicus* | Pd-PT1 | | GOFLEP_00509 | BAC0005\|acrA\|sp\|P0AE06\|ACRA_ECOLI | 84.171 | 398 | 62 | 1 | 1 | 398 | 1 | 397 | 0 | 642 | 100 | BAC0005\|acrA\|sp\|P0AE06\|ACRA_ECOLI |
| 13643_chromosome | acrB | *Phytobacter diazotrophicus* | Pd-PT1 | | GOFLEP_00508 | BAC0006\|acrB\|sp\|P31224\|ACRB_ECOLI | 89.228 | 1049 | 113 | 0 | 1 | 1049 | 1 | 1049 | 0 | 1907 | 100 | BAC0006\|acrB\|sp\|P31224\|ACRB_ECOLI |
| 13643_chromosome | acrD | *Phytobacter diazotrophicus* | Pd-PT1 | | GOFLEP_03568 | BAC0563\|acrD\|tr\|Q8ZN77\|Q8ZN77_SALTY | 90.725 | 1035 | 96 | 0 | 1 | 1035 | 1 | 1035 | 0 | 1945 | 99 | BAC0563\|acrD\|tr\|Q8ZN77\|Q8ZN77_SALTY |
| 13643_chromosome | actP/yjcG | *Phytobacter diazotrophicus* | Pd-PT1 | | GOFLEP_05431 | BAC0564\|actP/yjcG\|sp\|P32705\|ACTP_ECOL | 90.71 | 549 | 51 | 0 | 1 | 549 | 1 | 549 | 0 | 1009 | 100 | BAC0564\|actP/yjcG\|sp\|P32705\|ACTP_ECOLI |
| 13643_chromosome | arsB | *Phytobacter diazotrophicus* | Pd-PT1 | | GOFLEP_01977 | BAC0577\|arsB\|sp\|P74985\|ARSB_YEREN | 90.443 | 429 | 41 | 0 | 1 | 429 | 1 | 429 | 0 | 769 | 100 | BAC0577\|arsB\|sp\|P74985\|ARSB_YEREN |
| 13643_chromosome | arsC | *Phytobacter diazotrophicus* | Pd-PT1 | | GOFLEP_01976 | BAC0584\|arsC\|sp\|O50595\|ARSC_ACIMA | 83.688 | 141 | 23 | 0 | 1 | 141 | 1 | 141 | 3,01E-75 | 256 | 100 | BAC0584\|arsC\|sp\|O50595\|ARSC_ACIMA |
| 13643_chromosome | arsC | *Phytobacter diazotrophicus* | Pd-PT1 | | GOFLEP_02502 | BAC0584\|arsC\|sp\|O50595\|ARSC_ACIMA | 92.199 | 141 | 11 | 0 | 1 | 141 | 1 | 141 | 3,26E-80 | 269 | 100 | BAC0584\|arsC\|sp\|O50595\|ARSC_ACIMA |
| 13643_chromosome | arsH | *Phytobacter diazotrophicus* | Pd-PT1 | | GOFLEP_01979 | BAC0034\|arsH\|tr\|E8PS81\|E8PS81_YERPE | 92.241 | 232 | 18 | 0 | 1 | 232 | 1 | 232 | 7,10E-150 | 450 | 100 | BAC0034\|arsH\|tr\|E8PS81\|E8PS81_YERPE |
| 13643_chromosome | arsR | *Phytobacter diazotrophicus* | Pd-PT1 | | GOFLEP_01978 | BAC0588\|arsR\|tr\|P74986\|P74986_YEREN | 82.178 | 101 | 17 | 1 | 1 | 100 | 1 | 101 | 9.43e-59 | 172 | 94 | BAC0588\|arsR\|tr\|P74986\|P74986_YEREN |
| 13643_chromosome | baeR | *Phytobacter diazotrophicus* | Pd-PT1 | | GOFLEP_03226 | BAC0039\|baeR\|sp\|P69228\|BAER_ECOLI | 93.75 | 240 | 15 | 0 | 1 | 240 | 1 | 240 | 7,63E-154 | 461 | 100 | BAC0039\|baeR\|sp\|P69228\|BAER_ECOLI |
| 13643_chromosome | bcr | *Phytobacter diazotrophicus* | Pd-PT1 | | GOFLEP_03334 | BAC0041\|bcr\|sp\|P28246\|BCR_ECOLI | 85.859 | 396 | 56 | 0 | 1 | 396 | 1 | 396 | 0 | 662 | 99 | BAC0041\|bcr\|sp\|P28246\|BCR_ECOLI |
| 13643_chromosome | bhsA/ycfR/com | *Phytobacter diazotrophicus* | Pd-PT1 | | GOFLEP_02849 | BAC0049\|bhsA/ycfR/comC\|sp\|P0AB40\|BHSA | 81.176 | 85 | 16 | 0 | 1 | 85 | 1 | 85 | 2,21E-31 | 141 | 100 | BAC0049\|bhsA/ycfR/comC\|sp\|P0AB40\|BHSA_ |
| 13643_chromosome | copA | *Phytobacter diazotrophicus* | Pd-PT1 | | GOFLEP_00531 | BAC0725\|copA\|sp\|Q59385\|COPA_ECOLI | 85.252 | 834 | 122 | 1 | 1 | 833 | 1 | 834 | 0 | 1394 | 100 | BAC0725\|copA\|sp\|Q59385\|COPA_ECOLI |
| 13643_chromosome | corA | *Phytobacter diazotrophicus* | Pd-PT1 | | GOFLEP_05258 | BAC0641\|corA\|sp\|P0A2R8\|CORA_SALTY | 95.253 | 316 | 15 | 0 | 1 | 316 | 1 | 316 | 0 | 616 | 100 | BAC0641\|corA\|sp\|P0A2R8\|CORA_SALTY |
| 13643_chromosome | corC | *Phytobacter diazotrophicus* | Pd-PT1 | | GOFLEP_00962 | BAC0088\|corC\|sp\|P0A2L3\|CORC_SALTY | 93.836 | 292 | 17 | 1 | 1 | 291 | 1 | 292 | 0 | 529 | 100 | BAC0088\|corC\|sp\|P0A2L3\|CORC_SALTY |
| 13643_chromosome | corD | *Phytobacter diazotrophicus* | Pd-PT1 | | GOFLEP_00082 | BAC0644\|corD\|sp\|Q56017\|APAG_SALTY | 84.8 | 125 | 19 | 0 | 1 | 125 | 1 | 125 | 2.34e-77 | 220 | 100 | BAC0644\|corD\|sp\|Q56017\|APAG_SALTY |
| 13643_chromosome | cpxA | *Phytobacter diazotrophicus* | Pd-PT1 | | GOFLEP_05137 | BAC0532\|cpxA\|tr\|C4WZK5\|C4WZK5_KLEPN | 94.311 | 457 | 26 | 0 | 1 | 457 | 1 | 457 | 0 | 820 | 100 | BAC0532\|cpxA\|tr\|C4WZK5\|C4WZK5_KLEPN |
| 13643_chromosome | cpxR | *Phytobacter diazotrophicus* | Pd-PT1 | | GOFLEP_05138 | BAC0533\|cpxR\|tr\|C4WZK6\|C4WZK6_KLEPN | 96.121 | 232 | 9 | 0 | 1 | 232 | 1 | 232 | 4.62e-155 | 425 | 100 | BAC0533\|cpxR\|tr\|C4WZK6\|C4WZK6_KLEPN |
| 13643_chromosome | cueR/ybbI | *Phytobacter diazotrophicus* | Pd-PT1 | | GOFLEP_00573 | BAC0105\|cueR/ybbI\|sp\|P0A9G4\|CUER_ECO | 84.328 | 134 | 21 | 0 | 1 | 134 | 1 | 134 | 2.71e-86 | 243 | 97 | BAC0105\|cueR/ybbI\|sp\|P0A9G4\|CUER_ECOL |
| 13643_chromosome | cutA | *Phytobacter diazotrophicus* | Pd-PT1 | | GOFLEP_05519 | BAC0113\|cutA\|sp\|P69488\|CUTA_ECOLI | 80.392 | 102 | 20 | 0 | 6 | 107 | 11 | 112 | 8.94e-61 | 177 | 95 | BAC0113\|cutA\|sp\|P69488\|CUTA_ECOLI |
| 13643_chromosome | cutE/lnt | *Phytobacter diazotrophicus* | Pd-PT1 | | GOFLEP_00961 | BAC0115\|cutE/lnt\|sp\|P23930\|LNT_ECOLI | 83.398 | 512 | 85 | 0 | 1 | 512 | 1 | 512 | 0 | 882 | 100 | BAC0115\|cutE/lnt\|sp\|P23930\|LNT_ECOLI |
| 13643_chromosome | dsbA | *Phytobacter diazotrophicus* | Pd-PT1 | | GOFLEP_05077 | BAC0136\|dsbA\|sp\|P0AEG4\|DSBA_ECOLI | 80.769 | 208 | 39 | 1 | 1 | 207 | 1 | 208 | 3,51E-114 | 360 | 100 | BAC0136\|dsbA\|sp\|P0AEG4\|DSBA_ECOLI |
| 13643_chromosome | dsbB | *Phytobacter diazotrophicus* | Pd-PT1 | | GOFLEP_01691 | BAC0137\|dsbB\|sp\|P0A6M2\|DSBB_ECOLI | 82.955 | 176 | 30 | 0 | 1 | 176 | 1 | 176 | 1.18e-112 | 313 | 100 | BAC0137\|dsbB\|sp\|P0A6M2\|DSBB_ECOLI |
| 13643_chromosome | dsbC | *Phytobacter diazotrophicus* | Pd-PT1 | | GOFLEP_04070 | BAC0138\|dsbC\|sp\|P0AEG6\|DSBC_ECOLI | 82.278 | 237 | 41 | 1 | 1 | 237 | 1 | 236 | 5,42E-135 | 412 | 100 | BAC0138\|dsbC\|sp\|P0AEG6\|DSBC_ECOLI |
| 13643_chromosome | emmdR | *Phytobacter diazotrophicus* | Pd-PT1 | | GOFLEP_03099 | BAC0146\|emmdR\|tr\|D5CJ69\|D5CJ69_ENTC | 89.542 | 459 | 48 | 0 | 1 | 459 | 1 | 459 | 0 | 825 | 99 | BAC0146\|emmdR\|tr\|D5CJ69\|D5CJ69_ENTCC |
| 13643_chromosome | emrA | *Phytobacter diazotrophicus* | Pd-PT1 | | GOFLEP_03802 | BAC0147\|emrA\|sp\|P27303\|EMRA_ECOLI | 83.077 | 390 | 66 | 0 | 1 | 390 | 1 | 390 | 0 | 659 | 100 | BAC0147\|emrA\|sp\|P27303\|EMRA_ECOLI |
| 13643_chromosome | emrB | *Phytobacter diazotrophicus* | Pd-PT1 | | GOFLEP_03803 | BAC0148\|emrB\|sp\|P0AEJ0\|EMRB_ECOLI | 94.024 | 502 | 30 | 0 | 1 | 502 | 1 | 502 | 0 | 939 | 98 | BAC0148\|emrB\|sp\|P0AEJ0\|EMRB_ECOLI |

| | | | | | | | | | | | | | | | | | | |
|---|---|---|---|---|---|---|---|---|---|---|---|---|---|---|---|---|---|---|
| 13643_chromosome | emrD | *Phytobacter diazotrophicus* | Pd-PT1 | | GOFLEP_04996 | BAC0149\|emrD\|sp\|P31442\|EMRD_ECOLI | 82.308 | 390 | 69 | 0 | 1 | 390 | 1 | 390 | 0 | 566 | 94 | BAC0149\|emrD\|sp\|P31442\|EMRD_ECOLI |
| 13643_chromosome | emrR | *Phytobacter diazotrophicus* | Pd-PT1 | | GOFLEP_03801 | BAC0559\|emrR\|sp\|P0ACR9\|MPRA_ECOLI | 91.429 | 175 | 15 | 0 | 1 | 175 | 1 | 175 | 1,52E-105 | 335 | 99 | BAC0559\|emrR\|sp\|P0ACR9\|MPRA_ECOLI |
| 13643_chromosome | fabI | *Phytobacter diazotrophicus* | Pd-PT1 | | GOFLEP_02401 | BAC0156\|fabI\|sp\|P0AEK4\|FABI_ECOLI | 93.893 | 262 | 16 | 0 | 1 | 262 | 1 | 262 | 0 | 510 | 100 | BAC0156\|fabI\|sp\|P0AEK4\|FABI_ECOLI |
| 13643_chromosome | fieF/yiip | *Phytobacter diazotrophicus* | Pd-PT1 | | GOFLEP_05140 | BAC0167\|fieF/yiip\|sp\|P69380\|FIEF_ECOLI | 88.356 | 292 | 34 | 0 | 1 | 292 | 1 | 292 | 0 | 516 | 99 | BAC0167\|fieF/yiip\|sp\|P69380\|FIEF_ECOLI |
| 13643_chromosome | glpF | *Phytobacter diazotrophicus* | Pd-PT1 | | GOFLEP_05153 | BAC0181\|glpF\|sp\|P0AER0\|GLPF_ECOLI | 89.362 | 282 | 29 | 1 | 1 | 282 | 1 | 281 | 0 | 515 | 100 | BAC0181\|glpF\|sp\|P0AER0\|GLPF_ECOLI |
| 13643_chromosome | ibpA | *Phytobacter diazotrophicus* | Pd-PT1 | | GOFLEP_05006 | BAC0194\|ibpA\|sp\|P0C054\|IBPA_ECOLI | 94.161 | 137 | 8 | 0 | 1 | 137 | 1 | 137 | 9,34E-80 | 265 | 100 | BAC0194\|ibpA\|sp\|P0C054\|IBPA_ECOLI |
| 13643_chromosome | ibpB | *Phytobacter diazotrophicus* | Pd-PT1 | | GOFLEP_05005 | BAC0195\|ibpB\|sp\|P0C058\|IBPB_ECOLI | 80.986 | 142 | 27 | 0 | 1 | 142 | 1 | 142 | 2,54E-70 | 244 | 100 | BAC0195\|ibpB\|sp\|P0C058\|IBPB_ECOLI |
| 13643_chromosome | iclR | *Phytobacter diazotrophicus* | Pd-PT1 | | GOFLEP_05359 | BAC0196\|iclR\|sp\|P16528\|ICLR_ECOLI | 87.591 | 274 | 34 | 0 | 1 | 274 | 1 | 274 | 0 | 497 | 99 | BAC0196\|iclR\|sp\|P16528\|ICLR_ECOLI |
| 13643_chromosome | kexD | *Phytobacter diazotrophicus* | Pd-PT1 | | GOFLEP_02581 | BAC0492\|kexD\|tr\|A6TA71\|A6TA71_KLEP7 | 85.921 | 1037 | 146 | 0 | 1 | 1037 | 1 | 1037 | 0 | 1835 | 99 | BAC0492\|kexD\|tr\|A6TA71\|A6TA71_KLEP7 |
| 13643_chromosome | kpnE | *Phytobacter diazotrophicus* | Pd-PT1 | | GOFLEP_02482 | BAC0476\|kpnE\|tr\|C4X7Z3\|C4X7Z3_KLEPN | 81.667 | 120 | 22 | 0 | 1 | 120 | 1 | 120 | 1.63e-65 | 189 | 100 | BAC0476\|kpnE\|tr\|C4X7Z3\|C4X7Z3_KLEPN |
| 13643_chromosome | kpnF | *Phytobacter diazotrophicus* | Pd-PT1 | | GOFLEP_02481 | BAC0477\|kpnF\|tr\|C4X7Z4\|C4X7Z4_KLEPN | 83.486 | 109 | 18 | 0 | 1 | 109 | 1 | 109 | 6.4e-63 | 182 | 100 | BAC0477\|kpnF\|tr\|C4X7Z4\|C4X7Z4_KLEPN |
| 13643_chromosome | kpnO | *Phytobacter diazotrophicus* | Pd-PT1 | | GOFLEP_03353 | BAC0529\|kpnO\|tr\|C4XBC3\|C4XBC3_KLEPN | 82.4 | 375 | 54 | 3 | 1 | 373 | 1 | 365 | 0 | 606 | 100 | BAC0529\|kpnO\|tr\|C4XBC3\|C4XBC3_KLEPN |
| 13643_chromosome | marA | *Phytobacter diazotrophicus* | Pd-PT1 | | GOFLEP_02090 | BAC0560\|marA\|sp\|P0ACH5\|MARA_ECOLI | 92.126 | 127 | 10 | 0 | 1 | 127 | 1 | 127 | 2,63E-71 | 245 | 100 | BAC0560\|marA\|sp\|P0ACH5\|MARA_ECOLI |
| 13643_chromosome | marR | *Phytobacter diazotrophicus* | Pd-PT1 | | GOFLEP_02091 | BAC0561\|marR\|sp\|P27245\|MARR_ECOLI | 86.806 | 144 | 19 | 0 | 11 | 154 | 1 | 144 | 8.17e-94 | 263 | 94 | BAC0561\|marR\|sp\|P27245\|MARR_ECOLI |
| 13643_chromosome | mdfA/cmr | *Phytobacter diazotrophicus* | Pd-PT1 | | GOFLEP_01162 | BAC0208\|mdfA/cmr\|sp\|P0AEY8\|MDFA_ECO | 87.286 | 409 | 52 | 0 | 1 | 409 | 1 | 409 | 0 | 716 | 99 | BAC0208\|mdfA/cmr\|sp\|P0AEY8\|MDFA_ECOL |
| 13643_chromosome | mdtB/yegN | *Phytobacter diazotrophicus* | Pd-PT1 | | GOFLEP_03222 | BAC0211\|mdtB/yegN\|sp\|P76398\|MDTB_EC | 90.192 | 1040 | 102 | 0 | 1 | 1040 | 1 | 1040 | 0 | 1837 | 100 | BAC0211\|mdtB/yegN\|sp\|P76398\|MDTB_ECO |
| 13643_chromosome | mdtC/yegO | *Phytobacter diazotrophicus* | Pd-PT1 | | GOFLEP_03223 | BAC0212\|mdtC/yegO\|sp\|P76399\|MDTC_EC | 89.561 | 1025 | 107 | 0 | 1 | 1025 | 1 | 1025 | 0 | 1819 | 100 | BAC0212\|mdtC/yegO\|sp\|P76399\|MDTC_ECO |
| 13643_chromosome | mdtG/yceE | *Phytobacter diazotrophicus* | Pd-PT1 | | GOFLEP_02912 | BAC0215\|mdtG/yceE\|sp\|P25744\|MDTG_EC | 83.168 | 404 | 68 | 0 | 2 | 405 | 5 | 408 | 0 | 660 | 99 | BAC0215\|mdtG/yceE\|sp\|P25744\|MDTG_ECO |
| 13643_chromosome | mdtK/ydhE | *Phytobacter diazotrophicus* | Pd-PT1 | | GOFLEP_02684 | BAC0218\|mdtK/ydhE\|sp\|P37340\|MDTK_EC | 89.278 | 457 | 49 | 0 | 1 | 457 | 1 | 457 | 0 | 814 | 100 | BAC0218\|mdtK/ydhE\|sp\|P37340\|MDTK_ECO |
| 13643_chromosome | mgtA | *Phytobacter diazotrophicus* | Pd-PT1 | | GOFLEP_05648 | BAC0087\|mgtA\|sp\|P0ABB8\|ATMA_ECOLI | 85.128 | 901 | 131 | 1 | 1 | 901 | 1 | 898 | 0 | 1600 | 100 | BAC0087\|mgtA\|sp\|P0ABB8\|ATMA_ECOLI |
| 13643_chromosome | mntH/yfeP | *Phytobacter diazotrophicus* | Pd-PT1 | | GOFLEP_03527 | BAC0251\|mntH/yfeP\|sp\|P0A769\|MNTH_EC | 90.291 | 412 | 40 | 0 | 1 | 412 | 1 | 412 | 0 | 731 | 100 | BAC0251\|mntH/yfeP\|sp\|P0A769\|MNTH_ECO |
| 13643_chromosome | mntP/yebN | *Phytobacter diazotrophicus* | Pd-PT1 | | GOFLEP_01664 | BAC0252\|mntP/yebN\|sp\|P76264\|MNTP_EC | 82.796 | 186 | 32 | 0 | 1 | 186 | 1 | 186 | 2.72e-113 | 316 | 99 | BAC0252\|mntP/yebN\|sp\|P76264\|MNTP_ECO |
| 13643_chromosome | mntR | *Phytobacter diazotrophicus* | Pd-PT1 | | GOFLEP_01104 | BAC0253\|mntR\|sp\|P0A9F1\|MNTR_ECOLI | 89.542 | 153 | 15 | 1 | 1 | 152 | 1 | 153 | 6,73E-81 | 269 | 97 | BAC0253\|mntR\|sp\|P0A9F1\|MNTR_ECOLI |
| 13643_chromosome | modA | *Phytobacter diazotrophicus* | Pd-PT1 | | GOFLEP_01046 | BAC0609\|modA\|sp\|P37329\|MODA_ECOLI | 83.529 | 255 | 42 | 0 | 1 | 255 | 1 | 255 | 6.3e-160 | 439 | 99 | BAC0609\|modA\|sp\|P37329\|MODA_ECOLI |
| 13643_chromosome | modB | *Phytobacter diazotrophicus* | Pd-PT1 | | GOFLEP_01047 | BAC0610\|modB\|sp\|P0AF01\|MODB_ECOLI | 91.703 | 229 | 19 | 0 | 1 | 229 | 1 | 229 | 1.23e-140 | 388 | 100 | BAC0610\|modB\|sp\|P0AF01\|MODB_ECOLI |
| 13643_chromosome | modC | *Phytobacter diazotrophicus* | Pd-PT1 | | GOFLEP_01048 | BAC0611\|modC\|sp\|P09833\|MODC_ECOLI | 85.795 | 352 | 50 | 0 | 1 | 352 | 1 | 352 | 0 | 583 | 100 | BAC0611\|modC\|sp\|P09833\|MODC_ECOLI |
| 13643_chromosome | modE | *Phytobacter diazotrophicus* | Pd-PT1 | | GOFLEP_01043 | BAC0608\|modE\|sp\|P0A9G8\|MODE_ECOLI | 82.061 | 262 | 47 | 0 | 1 | 262 | 1 | 262 | 1.69e-141 | 393 | 100 | BAC0608\|modE\|sp\|P0A9G8\|MODE_ECOLI |
| 13643_chromosome | nfsA | *Phytobacter diazotrophicus* | Pd-PT1 | | GOFLEP_01178 | BAC0540\|nfsA\|sp\|P17117\|NFSA_ECOLI | 81.667 | 240 | 44 | 0 | 1 | 240 | 1 | 240 | 3,13E-128 | 398 | 100 | BAC0540\|nfsA\|sp\|P17117\|NFSA_ECOLI |
| 13643_chromosome | nikA | *Phytobacter diazotrophicus* | Pd-PT1 | | GOFLEP_04701 | BAC0270\|nikA\|sp\|P33590\|NIKA_ECOLI | 80.88 | 523 | 100 | 0 | 1 | 523 | 2 | 524 | 0 | 899 | 100 | BAC0270\|nikA\|sp\|P33590\|NIKA_ECOLI |
| 13643_chromosome | nikB | *Phytobacter diazotrophicus* | Pd-PT1 | | GOFLEP_04702 | BAC0271\|nikB\|sp\|P33591\|NIKB_ECOLI | 84.076 | 314 | 50 | 0 | 1 | 314 | 1 | 314 | 0 | 548 | 100 | BAC0271\|nikB\|sp\|P33591\|NIKB_ECOLI |
| 13643_chromosome | nikC | *Phytobacter diazotrophicus* | Pd-PT1 | | GOFLEP_04703 | BAC0272\|nikC\|sp\|P0AFA9\|NIKC_ECOLI | 84.477 | 277 | 43 | 0 | 1 | 277 | 1 | 277 | 5.59e-163 | 449 | 100 | BAC0272\|nikC\|sp\|P0AFA9\|NIKC_ECOLI |
| 13643_chromosome | nikR | *Phytobacter diazotrophicus* | Pd-PT1 | | GOFLEP_04706 | BAC0275\|nikR\|sp\|P0A6Z6\|NIKR_ECOLI | 81.818 | 132 | 24 | 0 | 1 | 132 | 1 | 132 | 2.55e-68 | 198 | 89 | BAC0275\|nikR\|sp\|P0A6Z6\|NIKR_ECOLI |
| 13643_chromosome | oqxA | *Phytobacter diazotrophicus* | Pd-PT1 | | GOFLEP_01801 | BAC0294\|oqxA\|tr\|Q69HW3\|Q69HW3_ECOL | 90.537 | 391 | 37 | 0 | 1 | 391 | 1 | 391 | 0 | 684 | 100 | BAC0294\|oqxA\|tr\|Q69HW3\|Q69HW3_ECOLX |
| 13643_chromosome | oqxB | *Phytobacter diazotrophicus* | Pd-PT1 | | GOFLEP_01800 | BAC0295\|oqxB\|tr\|Q69HW2\|Q69HW2_ECOL | 96.952 | 1050 | 32 | 0 | 1 | 1050 | 1 | 1050 | 0 | 2056 | 100 | BAC0295\|oqxB\|tr\|Q69HW2\|Q69HW2_ECOLX |
| 13643_chromosome | ostA/lptD | *Phytobacter diazotrophicus* | Pd-PT1 | | GOFLEP_00086 | BAC0296\|ostA/lptD\|sp\|P31554\|LPTD_ECOL | 82.398 | 784 | 134 | 3 | 9 | 788 | 1 | 784 | 0 | 1366 | 99 | BAC0296\|ostA/lptD\|sp\|P31554\|LPTD_ECOLI |
| 13643_chromosome | oxyRkp | *Phytobacter diazotrophicus* | Pd-PT1 | | GOFLEP_05190 | BAC0536\|oxyRkp\|tr\|C4WZN6\|C4WZN6_KLE | 97.705 | 305 | 7 | 0 | 1 | 305 | 1 | 305 | 0 | 611 | 100 | BAC0536\|oxyRkp\|tr\|C4WZN6\|C4WZN6_KLEP |
| 13643_chromosome | pcoA | *Phytobacter diazotrophicus* | Pd-PT1 | | GOFLEP_02978 | BAC0303\|pcoA\|sp\|Q47452\|PCOA_ECOLX | 100 | 605 | 0 | 0 | 1 | 605 | 1 | 605 | 0 | 1255 | 100 | BAC0303\|pcoA\|sp\|Q47452\|PCOA_ECOLX |
| 13643_chromosome | pcoB | *Phytobacter diazotrophicus* | Pd-PT1 | | GOFLEP_02977 | BAC0304\|pcoB\|sp\|Q47453\|PCOB_ECOLX | 100 | 296 | 0 | 0 | 3 | 298 | 1 | 296 | 0 | 609 | 99 | BAC0304\|pcoB\|sp\|Q47453\|PCOB_ECOLX |
| 13643_chromosome | pcoC | *Phytobacter diazotrophicus* | Pd-PT1 | | GOFLEP_02976 | BAC0305\|pcoC\|sp\|Q47454\|PCOC_ECOLX | 100 | 126 | 0 | 0 | 1 | 126 | 1 | 126 | 1,04E-75 | 256 | 100 | BAC0305\|pcoC\|sp\|Q47454\|PCOC_ECOLX |
| 13643_chromosome | pcoD | *Phytobacter diazotrophicus* | Pd-PT1 | | GOFLEP_02975 | BAC0306\|pcoD\|sp\|Q47455\|PCOD_ECOLX | 99.676 | 309 | 1 | 0 | 1 | 309 | 1 | 309 | 0 | 611 | 100 | BAC0306\|pcoD\|sp\|Q47455\|PCOD_ECOLX |
| 13643_chromosome | pcoE | *Phytobacter diazotrophicus* | Pd-PT1 | | GOFLEP_02972 | BAC0307\|pcoE\|sp\|Q47459\|PCOE_ECOLX | 90.972 | 144 | 13 | 0 | 1 | 144 | 1 | 144 | 1.94e-83 | 237 | 100 | BAC0307\|pcoE\|sp\|Q47459\|PCOE_ECOLX |
| 13643_chromosome | pcoR | *Phytobacter diazotrophicus* | Pd-PT1 | | GOFLEP_02974 | BAC0308\|pcoR\|sp\|Q47456\|PCOR_ECOLX | 99.558 | 226 | 1 | 0 | 1 | 226 | 1 | 226 | 4.31e-167 | 455 | 100 | BAC0308\|pcoR\|sp\|Q47456\|PCOR_ECOLX |
| 13643_chromosome | pcoS | *Phytobacter diazotrophicus* | Pd-PT1 | | GOFLEP_02973 | BAC0309\|pcoS\|sp\|Q47457\|PCOS_ECOLX | 98.712 | 466 | 6 | 0 | 1 | 466 | 1 | 466 | 0 | 945 | 100 | BAC0309\|pcoS\|sp\|Q47457\|PCOS_ECOLX |
| 13643_chromosome | phoB | *Phytobacter diazotrophicus* | Pd-PT1 | | GOFLEP_02831 | BAC0530\|phoB\|tr\|C4X6T6\|C4X6T6_KLEPN | 90.991 | 222 | 20 | 0 | 1 | 222 | 15 | 236 | 3,26E-136 | 417 | 99 | BAC0530\|phoB\|tr\|C4X6T6\|C4X6T6_KLEPN |
| 13643_chromosome | phoR | *Phytobacter diazotrophicus* | Pd-PT1 | | GOFLEP_02832 | BAC0531\|phoR\|tr\|C4X6T5\|C4X6T5_KLEPN | 81.59 | 478 | 87 | 1 | 1 | 477 | 5 | 482 | 0 | 827 | 99 | BAC0531\|phoR\|tr\|C4X6T5\|C4X6T5_KLEPN |
| 13643_chromosome | pitA | *Phytobacter diazotrophicus* | Pd-PT1 | | GOFLEP_04753 | BAC0312\|pitA\|sp\|P0AFJ7\|PITA_ECOLI | 85.972 | 499 | 69 | 1 | 1 | 498 | 1 | 499 | 0 | 844 | 100 | BAC0312\|pitA\|sp\|P0AFJ7\|PITA_ECOLI |
| 13643_chromosome | pstA | *Phytobacter diazotrophicus* | Pd-PT1 | | GOFLEP_05036 | BAC0315\|pstA\|sp\|P07654\|PSTA_ECOLI | 91.525 | 295 | 25 | 0 | 1 | 295 | 1 | 295 | 0 | 544 | 100 | BAC0315\|pstA\|sp\|P07654\|PSTA_ECOLI |
| 13643_chromosome | pstB | *Phytobacter diazotrophicus* | Pd-PT1 | | GOFLEP_05035 | BAC0316\|pstB\|sp\|P0AAH0\|PSTB_ECOLI | 97.276 | 257 | 7 | 0 | 1 | 257 | 1 | 257 | 0 | 526 | 100 | BAC0316\|pstB\|sp\|P0AAH0\|PSTB_ECOLI |
| 13643_chromosome | pstC | *Phytobacter diazotrophicus* | Pd-PT1 | | GOFLEP_05037 | BAC0317\|pstC\|sp\|P0AGH8\|PSTC_ECOLI | 94.984 | 319 | 16 | 0 | 1 | 319 | 1 | 319 | 0 | 594 | 100 | BAC0317\|pstC\|sp\|P0AGH8\|PSTC_ECOLI |
| 13643_chromosome | pstS | *Phytobacter diazotrophicus* | Pd-PT1 | | GOFLEP_05038 | BAC0318\|pstS\|sp\|P0AG82\|PSTS_ECOLI | 87.861 | 346 | 42 | 0 | 1 | 346 | 1 | 346 | 0 | 602 | 100 | BAC0318\|pstS\|sp\|P0AG82\|PSTS_ECOLI |
| 13643_chromosome | rcnR/yohL | *Phytobacter diazotrophicus* | Pd-PT1 | | GOFLEP_03678 | BAC0332\|rcnR/yohL\|sp\|P64530\|RCNR_ECO | 87.778 | 90 | 11 | 0 | 1 | 90 | 1 | 90 | 2,23E-39 | 161 | 100 | BAC0332\|rcnR/yohL\|sp\|P64530\|RCNR_ECOL |
| 13643_chromosome | robA | *Phytobacter diazotrophicus* | Pd-PT1 | | GOFLEP_00009 | BAC0334\|robA\|sp\|P0ACI0\|ROB_ECOLI | 81.315 | 289 | 54 | 0 | 1 | 289 | 1 | 289 | 2,26E-164 | 494 | 100 | BAC0334\|robA\|sp\|P0ACI0\|ROB_ECOLI |
| 13643_chromosome | rpoS | *Phytobacter diazotrophicus* | Pd-PT1 | | GOFLEP_03896 | BAC0335\|rpoS\|sp\|P35540\|RPOS_SHIFL | 98.788 | 330 | 4 | 0 | 1 | 330 | 1 | 330 | 0 | 652 | 100 | BAC0335\|rpoS\|sp\|P35540\|RPOS_SHIFL |
| 13643_chromosome | silA | *Phytobacter diazotrophicus* | Pd-PT1 | | GOFLEP_02985 | BAC0341\|silA\|sp\|Q9ZHC9\|SILA_SALTM | 99.332 | 1048 | 7 | 0 | 1 | 1048 | 1 | 1048 | 0 | 2106 | 100 | BAC0341\|silA\|sp\|Q9ZHC9\|SILA_SALTM |
| 13643_chromosome | silB | *Phytobacter diazotrophicus* | Pd-PT1 | | GOFLEP_02986 | BAC0342\|silB\|sp\|Q9ZHD0\|SILB_SALTM | 96.279 | 430 | 16 | 0 | 1 | 430 | 1 | 430 | 0 | 858 | 100 | BAC0342\|silB\|sp\|Q9ZHD0\|SILB_SALTM |
| 13643_chromosome | silC | *Phytobacter diazotrophicus* | Pd-PT1 | | GOFLEP_02988 | BAC0343\|silC\|sp\|Q9ZHD2\|SILC_SALTM | 96.746 | 461 | 15 | 0 | 1 | 461 | 1 | 461 | 0 | 908 | 100 | BAC0343\|silC\|sp\|Q9ZHD2\|SILC_SALTM |
| 13643_chromosome | silE | *Phytobacter diazotrophicus* | Pd-PT1 | | GOFLEP_02991 | BAC0344\|silE\|sp\|Q9Z4N3\|SILE_SALTM | 80.42 | 143 | 28 | 0 | 1 | 143 | 1 | 143 | 1.19e-84 | 239 | 100 | BAC0344\|silE\|sp\|Q9Z4N3\|SILE_SALTM |
| 13643_chromosome | silF | *Phytobacter diazotrophicus* | Pd-PT1 | | GOFLEP_02987 | tr\|R4WBT7\|R4WBT7_KLEPN | 97.436 | 117 | 3 | 0 | 1 | 117 | 1 | 117 | 1.37e-82 | 232 | 100 | tr\|R4WBT7\|R4WBT7_KLEPN |
| 13643_chromosome | silP | *Phytobacter diazotrophicus* | Pd-PT1 | | GOFLEP_02983 | BAC0346\|silP\|sp\|Q9ZHC7\|SILP_SALTM | 98.157 | 814 | 14 | 1 | 1 | 813 | 11 | 824 | 0 | 1625 | 100 | BAC0346\|silP\|sp\|Q9ZHC7\|SILP_SALTM |
| 13643_chromosome | silR | *Phytobacter diazotrophicus* | Pd-PT1 | | GOFLEP_02989 | BAC0347\|silR\|sp\|Q9ZHD3\|SILR_SALTM | 92.982 | 228 | 14 | 2 | 1 | 226 | 1 | 228 | 1,07E-136 | 419 | 100 | BAC0347\|silR\|sp\|Q9ZHD3\|SILR_SALTM |
| 13643_chromosome | silS | *Phytobacter diazotrophicus* | Pd-PT1 | | GOFLEP_02990 | BAC0348\|silS\|sp\|Q9ZHD4\|SILS_SALTM | 92.713 | 494 | 32 | 3 | 1 | 490 | 1 | 494 | 0 | 922 | 99 | BAC0348\|silS\|sp\|Q9ZHD4\|SILS_SALTM |
| 13643_chromosome | smdA | *Phytobacter diazotrophicus* | Pd-PT1 | | GOFLEP_00477 | BAC0353\|smdA\|tr\|A7VN01\|A7VN01_SERMA | 81.261 | 587 | 110 | 0 | 1 | 587 | 1 | 587 | 0 | 951 | 100 | BAC0353\|smdA\|tr\|A7VN01\|A7VN01_SERMA |
| 13643_chromosome | sodA | *Phytobacter diazotrophicus* | Pd-PT1 | | GOFLEP_05133 | BAC0368\|sodA\|sp\|P00448\|SODM_ECOLI | 97.087 | 206 | 6 | 0 | 1 | 206 | 1 | 206 | 1,32E-136 | 417 | 100 | BAC0368\|sodA\|sp\|P00448\|SODM_ECOLI |
| 13643_chromosome | sodB | *Phytobacter diazotrophicus* | Pd-PT1 | | GOFLEP_02673 | BAC0707\|sodB\|sp\|P0AGD3\|SODF_ECOLI | 90.674 | 193 | 18 | 0 | 1 | 193 | 1 | 193 | 2,05E-117 | 367 | 100 | BAC0707\|sodB\|sp\|P0AGD3\|SODF_ECOLI |
| 13643_chromosome | soxR | *Phytobacter diazotrophicus* | Pd-PT1 | | GOFLEP_05421 | BAC0370\|soxR\|sp\|P0ACS2\|SOXR_ECOLI | 88.816 | 152 | 17 | 0 | 1 | 152 | 1 | 152 | 7,89E-86 | 281 | 100 | BAC0370\|soxR\|sp\|P0ACS2\|SOXR_ECOLI |
| 13643_chromosome | soxS | *Phytobacter diazotrophicus* | Pd-PT1 | | GOFLEP_05420 | BAC0371\|soxS\|sp\|P0A9E2\|SOXS_ECOLI | 90.476 | 105 | 10 | 0 | 1 | 105 | 1 | 105 | 3.8e-69 | 197 | 98 | BAC0371\|soxS\|sp\|P0A9E2\|SOXS_ECOLI |
| 13643_chromosome | sugE | *Phytobacter diazotrophicus* | Pd-PT1 | | GOFLEP_05534 | BAC0378\|sugE\|sp\|P69937\|SUGE_ECOLI | 87.5 | 104 | 13 | 0 | 1 | 104 | 1 | 104 | 3.32e-59 | 172 | 99 | BAC0378\|sugE\|sp\|P69937\|SUGE_ECOLI |
| 13643_chromosome | tolC | *Phytobacter diazotrophicus* | Pd-PT1 | | GOFLEP_04241 | BAC0393\|tolC\|sp\|P02930\|TOLC_ECOLI | 86.57 | 484 | 61 | 2 | 1 | 480 | 1 | 484 | 0 | 825 | 99 | BAC0393\|tolC\|sp\|P02930\|TOLC_ECOLI |
| 13643_chromosome | ychH | *Phytobacter diazotrophicus* | Pd-PT1 | | GOFLEP_01983 | BAC0434\|ychH\|sp\|P0AB49\|YCHH_ECOLI | 88.043 | 92 | 10 | 1 | 1 | 91 | 1 | 92 | 9,57E-32 | 140 | 100 | BAC0434\|ychH\|sp\|P0AB49\|YCHH_ECOLI |
| 13643_chromosome | yieF | *Phytobacter diazotrophicus* | Pd-PT1 | | GOFLEP_05028 | BAC0541\|yieF\|sp\|P0AGE6\|YIEF_ECOLI | 86.631 | 187 | 25 | 0 | 1 | 187 | 1 | 187 | 2.32e-122 | 338 | 99 | BAC0541\|yieF\|sp\|P0AGE6\|YIEF_ECOLI |
| 13643_chromosome | zntR/yhdM | *Phytobacter diazotrophicus* | Pd-PT1 | | GOFLEP_04530 | BAC0462\|zntR/yhdM\|sp\|P0ACS5\|ZNTR_EC | 86.861 | 137 | 18 | 0 | 1 | 137 | 1 | 137 | 9.85e-90 | 252 | 99 | BAC0462\|zntR/yhdM\|sp\|P0ACS5\|ZNTR_ECO |
| 13643_chromosome | znuB/yebI | *Phytobacter diazotrophicus* | Pd-PT1 | | GOFLEP_01619 | BAC0464\|znuB/yebI\|sp\|P39832\|ZNUB_ECO | 93.103 | 261 | 18 | 0 | 1 | 261 | 1 | 261 | 2,35E-158 | 476 | 100 | BAC0464\|znuB/yebI\|sp\|P39832\|ZNUB_ECOL |
| 13643_chromosome | znuC/yebM | *Phytobacter diazotrophicus* | Pd-PT1 | | GOFLEP_01620 | BAC0465\|znuC/yebM\|sp\|P0A9X1\|ZNUC_EC | 88 | 250 | 30 | 0 | 1 | 250 | 1 | 250 | 2,53E-148 | 450 | 99 | BAC0465\|znuC/yebM\|sp\|P0A9X1\|ZNUC_ECO |
| 13643_chromosome | zraR/hydH | *Phytobacter diazotrophicus* | Pd-PT1 | | GOFLEP_05342 | BAC0467\|zraR/hydH\|sp\|P14375\|ZRAR_ECO | 83.296 | 443 | 72 | 1 | 1 | 443 | 1 | 441 | 0 | 745 | 100 | BAC0467\|zraR/hydH\|sp\|P14375\|ZRAR_ECOL |
| 13643_chromosome | zupT/ygiE | *Phytobacter diazotrophicus* | Pd-PT1 | | GOFLEP_04245 | BAC0469\|zupT/ygiE\|sp\|P0A8H3\|ZUPT_ECO | 88.803 | 259 | 27 | 1 | 1 | 259 | 1 | 257 | 9,00E-142 | 431 | 100 | BAC0469\|zupT/ygiE\|sp\|P0A8H3\|ZUPT_ECOL |
| 13643_chromosome | zur/yjbK | *Phytobacter diazotrophicus* | Pd-PT1 | | GOFLEP_05400 | BAC0470\|zur/yjbK\|sp\|P0AC51\|ZUR_ECOLI | 88.304 | 171 | 20 | 0 | 1 | 171 | 1 | 171 | 2.17e-114 | 317 | 100 | BAC0470\|zur/yjbK\|sp\|P0AC51\|ZUR_ECOLI |
| 13643_plasmid_1 | merA | *Phytobacter diazotrophicus* | Pd-PT1 | 1 | JLDAFO_0043 | sp\|P94702\|MERA_ENTAG | 99.465 | 561 | 3 | 0 | 1 | 561 | 1 | 561 | 0 | 1131 | 100 | sp\|P94702\|MERA_ENTAG |
| 13643_plasmid_1 | merC | *Phytobacter diazotrophicus* | Pd-PT1 | 1 | JLDAFO_0044 | BAC0664\|merC\|tr\|O66048\|O66048_PSEST | 80.142 | 141 | 28 | 0 | 1 | 141 | 1 | 141 | 2,01E-63 | 226 | 100 | BAC0664\|merC\|tr\|O66048\|O66048_PSEST |
| 13643_plasmid_1 | merD | *Phytobacter diazotrophicus* | Pd-PT1 | 1 | JLDAFO_0042 | sp\|P0A2Q7\|MERD_ENTAG | 100 | 121 | 0 | 0 | 1 | 121 | 1 | 121 | 1.72e-83 | 235 | 100 | sp\|P0A2Q7\|MERD_ENTAG |
| 13643_plasmid_1 | merE | *Phytobacter diazotrophicus* | Pd-PT1 | 1 | JLDAFO_0041 | BAC0672\|merE\|tr\|Q79BE4\|Q79BE4_PSEST | 96.154 | 78 | 3 | 0 | 1 | 78 | 1 | 78 | 2,00E-51 | 150 | 100 | BAC0672\|merE\|tr\|Q79BE4\|Q79BE4_PSEST |
| 13643_plasmid_1 | merP | *Phytobacter diazotrophicus* | Pd-PT1 | 1 | JLDAFO_0045 | sp\|P0A218\|MERP_ENTCL | 100 | 91 | 0 | 0 | 1 | 91 | 1 | 91 | 9,90E-49 | 182 | 100 | sp\|P0A218\|MERP_ENTCL |
| 13643_plasmid_1 | merR | *Phytobacter diazotrophicus* | Pd-PT1 | 1 | JLDAFO_0047 | BAC0689\|merR\|tr\|Q934S8\|Q934S8_THIFE | 88.742 | 151 | 17 | 0 | 1 | 151 | 1 | 151 | 1.76e-98 | 275 | 100 | BAC0689\|merR\|tr\|Q934S8\|Q934S8_THIFE |
| 13643_plasmid_1 | merT | *Phytobacter diazotrophicus* | Pd-PT1 | 1 | JLDAFO_0046 | sp\|P94700\|MERT_ENTAG | 100 | 120 | 0 | 0 | 2 | 121 | 7 | 126 | 2.75e-84 | 237 | 99 | sp\|P94700\|MERT_ENTAG |
| 13643_plasmid_1 | qacEdelta1 | *Phytobacter diazotrophicus* | Pd-PT1 | 1 | JLDAFO_0017 | BAC0323\|qacEdelta1\|tr\|Q7BQY4\|Q7BQY4_P | 100 | 115 | 0 | 0 | 1 | 115 | 1 | 115 | 2,07E-61 | 219 | 100 | BAC0323\|qacEdelta1\|tr\|Q7BQY4\|Q7BQY4_PS |
| 14244_chromosome | acrA | *Phytobacter ursingii* | Pu-PT4i | | HINFBD_04353 | BAC0005\|acrA\|sp\|P0AE06\|ACRA_ECOLI | 84.962 | 399 | 58 | 1 | 1 | 399 | 1 | 397 | 0 | 650 | 100 | BAC0005\|acrA\|sp\|P0AE06\|ACRA_ECOLI |
| 14244_chromosome | acrB | *Phytobacter ursingii* | Pu-PT4i | | HINFBD_04352 | BAC0006\|acrB\|sp\|P31224\|ACRB_ECOLI | 89.418 | 1049 | 111 | 0 | 1 | 1049 | 1 | 1049 | 0 | 1913 | 100 | BAC0006\|acrB\|sp\|P31224\|ACRB_ECOLI |
| 14244_chromosome | acrD | *Phytobacter ursingii* | Pu-PT4i | | HINFBD_01544 | BAC0563\|acrD\|tr\|Q8ZN77\|Q8ZN77_SALTY | 90.531 | 1035 | 98 | 0 | 1 | 1035 | 1 | 1035 | 0 | 1940 | 99 | BAC0563\|acrD\|tr\|Q8ZN77\|Q8ZN77_SALTY |
| 14244_chromosome | actP/yjcG | *Phytobacter ursingii* | Pu-PT4i | | HINFBD_03541 | BAC0564\|actP/yjcG\|sp\|P32705\|ACTP_ECOL | 91.075 | 549 | 49 | 0 | 1 | 549 | 1 | 549 | 0 | 1011 | 100 | BAC0564\|actP/yjcG\|sp\|P32705\|ACTP_ECOLI |
| 14244_chromosome | arsA | *Phytobacter ursingii* | Pu-PT4i | | HINFBD_00258 | BAC0030\|arsA\|sp\|P52145\|ARSA2_ECOLX | 99.142 | 583 | 5 | 0 | 1 | 583 | 1 | 583 | 0 | 1181 | 100 | BAC0030\|arsA\|sp\|P52145\|ARSA2_ECOLX |
| 14244_chromosome | arsA | *Phytobacter ursingii* | Pu-PT4i | | HINFBD_05625 | BAC0030\|arsA\|sp\|P52145\|ARSA2_ECOLX | 99.142 | 583 | 5 | 0 | 1 | 583 | 1 | 583 | 0 | 1181 | 100 | BAC0030\|arsA\|sp\|P52145\|ARSA2_ECOLX |
| 14244_chromosome | arsB | *Phytobacter ursingii* | Pu-PT4i | | HINFBD_00257 | BAC0576\|arsB\|sp\|P52146\|ARSB2_ECOLX | 99.534 | 429 | 2 | 0 | 1 | 429 | 1 | 429 | 0 | 822 | 100 | BAC0576\|arsB\|sp\|P52146\|ARSB2_ECOLX |

| | | | | | | | | | | | | | | | | | | |
|---|---|---|---|---|---|---|---|---|---|---|---|---|---|---|---|---|---|---|
| 14244_chromosome | arsB | *Phytobacter ursingii* | Pu-PT4i | | HINFBD_05626 | BAC0576\|arsB\|sp\|P52146\|ARSB2_ECOLX | 99.534 | 429 | 2 | 0 | 1 | 429 | 1 | 429 | 0 | 822 | 100 | BAC0576\|arsB\|sp\|P52146\|ARSB2_ECOLX |
| 14244_chromosome | arsC | *Phytobacter ursingii* | Pu-PT4i | | HINFBD_00256 | BAC0583\|arsC\|sp\|P52147\|ARSC2_ECOLX | 99.291 | 141 | 1 | 0 | 1 | 141 | 1 | 141 | 1.43e-102 | 285 | 100 | BAC0583\|arsC\|sp\|P52147\|ARSC2_ECOLX |
| 14244_chromosome | arsC | *Phytobacter ursingii* | Pu-PT4i | | HINFBD_05627 | BAC0583\|arsC\|sp\|P52147\|ARSC2_ECOLX | 99.291 | 141 | 1 | 0 | 1 | 141 | 1 | 141 | 1.43e-102 | 285 | 100 | BAC0583\|arsC\|sp\|P52147\|ARSC2_ECOLX |
| 14244_chromosome | arsD | *Phytobacter ursingii* | Pu-PT4i | | HINFBD_00259 | BAC0587\|arsD\|sp\|P52148\|ARSD2_ECOLX | 98.333 | 120 | 2 | 0 | 1 | 120 | 1 | 120 | 1,76E-71 | 245 | 100 | BAC0587\|arsD\|sp\|P52148\|ARSD2_ECOLX |
| 14244_chromosome | arsD | *Phytobacter ursingii* | Pu-PT4i | | HINFBD_05624 | BAC0587\|arsD\|sp\|P52148\|ARSD2_ECOLX | 98.333 | 120 | 2 | 0 | 1 | 120 | 1 | 120 | 1,76E-71 | 245 | 100 | BAC0587\|arsD\|sp\|P52148\|ARSD2_ECOLX |
| 14244_chromosome | arsR | *Phytobacter ursingii* | Pu-PT4i | | HINFBD_00260 | BAC0591\|arsR\|sp\|P52144\|ARSR2_ECOLX | 100 | 117 | 0 | 0 | 1 | 117 | 1 | 117 | 2.09e-84 | 237 | 100 | BAC0591\|arsR\|sp\|P52144\|ARSR2_ECOLX |
| 14244_chromosome | arsR | *Phytobacter ursingii* | Pu-PT4i | | HINFBD_05623 | BAC0591\|arsR\|sp\|P52144\|ARSR2_ECOLX | 100 | 117 | 0 | 0 | 1 | 117 | 1 | 117 | 2.09e-84 | 237 | 100 | BAC0591\|arsR\|sp\|P52144\|ARSR2_ECOLX |
| 14244_chromosome | baeR | *Phytobacter ursingii* | Pu-PT4i | | HINFBD_01250 | BAC0039\|baeR\|sp\|P69228\|BAER_ECOLI | 93.333 | 240 | 16 | 0 | 1 | 240 | 1 | 240 | 1,82E-151 | 457 | 100 | BAC0039\|baeR\|sp\|P69228\|BAER_ECOLI |
| 14244_chromosome | bcr | *Phytobacter ursingii* | Pu-PT4i | | HINFBD_01343 | BAC0041\|bcr\|sp\|P28246\|BCR_ECOLI | 86.364 | 396 | 54 | 0 | 1 | 396 | 1 | 396 | 0 | 663 | 99 | BAC0041\|bcr\|sp\|P28246\|BCR_ECOLI |
| 14244_chromosome | bhsA/ycfR/com | *Phytobacter ursingii* | Pu-PT4i | | HINFBD_00829 | BAC0049\|bhsA/ycfR/comC\|sp\|P0AB40\|BHSA | 81.176 | 85 | 16 | 0 | 1 | 85 | 1 | 85 | 8.06e-48 | 142 | 100 | BAC0049\|bhsA/ycfR/comC\|sp\|P0AB40\|BHSA_ |
| 14244_chromosome | copA | *Phytobacter ursingii* | Pu-PT4i | | HINFBD_04375 | BAC0725\|copA\|sp\|Q59385\|COPA_ECOLI | 84.892 | 834 | 125 | 1 | 1 | 833 | 1 | 834 | 0 | 1397 | 100 | BAC0725\|copA\|sp\|Q59385\|COPA_ECOLI |
| 14244_chromosome | corA | *Phytobacter ursingii* | Pu-PT4i | | HINFBD_02699 | BAC0641\|corA\|sp\|P0A2R8\|CORA_SALTY | 95.253 | 316 | 15 | 0 | 1 | 316 | 1 | 316 | 0 | 616 | 100 | BAC0641\|corA\|sp\|P0A2R8\|CORA_SALTY |
| 14244_chromosome | corC | *Phytobacter ursingii* | Pu-PT4i | | HINFBD_04742 | BAC0088\|corC\|sp\|P0A2L3\|CORC_SALTY | 94.178 | 292 | 16 | 1 | 1 | 291 | 1 | 292 | 0 | 529 | 100 | BAC0088\|corC\|sp\|P0A2L3\|CORC_SALTY |
| 14244_chromosome | corD | *Phytobacter ursingii* | Pu-PT4i | | HINFBD_03911 | BAC0644\|corD\|sp\|Q56017\|APAG_SALTY | 85.6 | 125 | 18 | 0 | 1 | 125 | 1 | 125 | 1,25E-61 | 221 | 100 | BAC0644\|corD\|sp\|Q56017\|APAG_SALTY |
| 14244_chromosome | cpxA | *Phytobacter ursingii* | Pu-PT4i | | HINFBD_03175 | BAC0532\|cpxA\|tr\|C4WZK5\|C4WZK5_KLEPN | 93.873 | 457 | 28 | 0 | 1 | 457 | 1 | 457 | 0 | 815 | 100 | BAC0532\|cpxA\|tr\|C4WZK5\|C4WZK5_KLEPN |
| 14244_chromosome | cpxR | *Phytobacter ursingii* | Pu-PT4i | | HINFBD_03176 | BAC0533\|cpxR\|tr\|C4WZK6\|C4WZK6_KLEPN | 96.121 | 232 | 9 | 0 | 1 | 232 | 1 | 232 | 4.62e-155 | 425 | 100 | BAC0533\|cpxR\|tr\|C4WZK6\|C4WZK6_KLEPN |
| 14244_chromosome | cueR/ybbI | *Phytobacter ursingii* | Pu-PT4i | | HINFBD_04376 | BAC0105\|cueR/ybbI\|sp\|P0A9G4\|CUER_ECO | 85.075 | 134 | 20 | 0 | 1 | 134 | 1 | 134 | 9,91E-72 | 244 | 96 | BAC0105\|cueR/ybbI\|sp\|P0A9G4\|CUER_ECOL |
| 14244_chromosome | cutE/lnt | *Phytobacter ursingii* | Pu-PT4i | | HINFBD_04741 | BAC0115\|cutE/lnt\|sp\|P23930\|LNT_ECOLI | 83.953 | 511 | 82 | 0 | 1 | 511 | 1 | 511 | 0 | 886 | 99 | BAC0115\|cutE/lnt\|sp\|P23930\|LNT_ECOLI |
| 14244_chromosome | dsbA | *Phytobacter ursingii* | Pu-PT4i | | HINFBD_03108 | BAC0136\|dsbA\|sp\|P0AEG4\|DSBA_ECOLI | 81.25 | 208 | 38 | 1 | 1 | 207 | 1 | 208 | 5.45e-131 | 362 | 100 | BAC0136\|dsbA\|sp\|P0AEG4\|DSBA_ECOLI |
| 14244_chromosome | dsbB | *Phytobacter ursingii* | Pu-PT4i | | HINFBD_05436 | BAC0137\|dsbB\|sp\|P0A6M2\|DSBB_ECOLI | 81.818 | 176 | 32 | 0 | 1 | 176 | 1 | 176 | 2.84e-111 | 310 | 100 | BAC0137\|dsbB\|sp\|P0A6M2\|DSBB_ECOLI |
| 14244_chromosome | dsbC | *Phytobacter ursingii* | Pu-PT4i | | HINFBD_02000 | BAC0138\|dsbC\|sp\|P0AEG6\|DSBC_ECOLI | 81.435 | 237 | 43 | 1 | 1 | 237 | 1 | 236 | 4,50E-134 | 413 | 100 | BAC0138\|dsbC\|sp\|P0AEG6\|DSBC_ECOLI |
| 14244_chromosome | emmdR | *Phytobacter ursingii* | Pu-PT4i | | HINFBD_01024 | BAC0146\|emmdR\|tr\|D5CJ69\|D5CJ69_ENTC | 89.542 | 459 | 48 | 0 | 1 | 459 | 1 | 459 | 0 | 825 | 99 | BAC0146\|emmdR\|tr\|D5CJ69\|D5CJ69_ENTCC |
| 14244_chromosome | emrA | *Phytobacter ursingii* | Pu-PT4i | | HINFBD_01772 | BAC0147\|emrA\|sp\|P27303\|EMRA_ECOLI | 83.077 | 390 | 66 | 0 | 1 | 390 | 1 | 390 | 0 | 660 | 100 | BAC0147\|emrA\|sp\|P27303\|EMRA_ECOLI |
| 14244_chromosome | emrB | *Phytobacter ursingii* | Pu-PT4i | | HINFBD_01773 | BAC0148\|emrB\|sp\|P0AEJ0\|EMRB_ECOLI | 93.426 | 502 | 33 | 0 | 1 | 502 | 1 | 502 | 0 | 937 | 98 | BAC0148\|emrB\|sp\|P0AEJ0\|EMRB_ECOLI |
| 14244_chromosome | emrD | *Phytobacter ursingii* | Pu-PT4i | | HINFBD_03025 | BAC0149\|emrD\|sp\|P31442\|EMRD_ECOLI | 82.234 | 394 | 69 | 1 | 1 | 394 | 1 | 393 | 0 | 569 | 95 | BAC0149\|emrD\|sp\|P31442\|EMRD_ECOLI |
| 14244_chromosome | emrR | *Phytobacter ursingii* | Pu-PT4i | | HINFBD_01771 | BAC0559\|emrR\|sp\|P0ACR9\|MPRA_ECOLI | 90.857 | 175 | 16 | 0 | 1 | 175 | 1 | 175 | 4.55e-121 | 334 | 99 | BAC0559\|emrR\|sp\|P0ACR9\|MPRA_ECOLI |
| 14244_chromosome | fabI | *Phytobacter ursingii* | Pu-PT4i | | HINFBD_05708 | BAC0156\|fabI\|sp\|P0AEK4\|FABI_ECOLI | 93.893 | 262 | 16 | 0 | 1 | 262 | 1 | 262 | 0 | 510 | 100 | BAC0156\|fabI\|sp\|P0AEK4\|FABI_ECOLI |
| 14244_chromosome | fieF/yiip | *Phytobacter ursingii* | Pu-PT4i | | HINFBD_03178 | BAC0167\|fieF/yiip\|sp\|P69380\|FIEF_ECOLI | 87.671 | 292 | 36 | 0 | 1 | 292 | 1 | 292 | 0 | 516 | 99 | BAC0167\|fieF/yiip\|sp\|P69380\|FIEF_ECOLI |
| 14244_chromosome | glpF | *Phytobacter ursingii* | Pu-PT4i | | HINFBD_02147 | BAC0181\|glpF\|sp\|P0AER0\|GLPF_ECOLI | 92.308 | 78 | 6 | 0 | 1 | 78 | 1 | 78 | 2,22E-31 | 147 | 96 | BAC0181\|glpF\|sp\|P0AER0\|GLPF_ECOLI |
| 14244_chromosome | glpF | *Phytobacter ursingii* | Pu-PT4i | | HINFBD_03191 | BAC0181\|glpF\|sp\|P0AER0\|GLPF_ECOLI | 89.362 | 282 | 29 | 1 | 1 | 282 | 1 | 281 | 0 | 515 | 100 | BAC0181\|glpF\|sp\|P0AER0\|GLPF_ECOLI |
| 14244_chromosome | ibpA | *Phytobacter ursingii* | Pu-PT4i | | HINFBD_03037 | BAC0194\|ibpA\|sp\|P0C054\|IBPA_ECOLI | 94.161 | 137 | 8 | 0 | 1 | 137 | 1 | 137 | 1.9e-95 | 266 | 100 | BAC0194\|ibpA\|sp\|P0C054\|IBPA_ECOLI |
| 14244_chromosome | ibpB | *Phytobacter ursingii* | Pu-PT4i | | HINFBD_03036 | BAC0195\|ibpB\|sp\|P0C058\|IBPB_ECOLI | 80.986 | 142 | 27 | 0 | 1 | 142 | 1 | 142 | 5,01E-70 | 243 | 100 | BAC0195\|ibpB\|sp\|P0C058\|IBPB_ECOLI |
| 14244_chromosome | iclR | *Phytobacter ursingii* | Pu-PT4i | | HINFBD_03463 | BAC0196\|iclR\|sp\|P16528\|ICLR_ECOLI | 87.226 | 274 | 35 | 0 | 1 | 274 | 1 | 274 | 0 | 495 | 99 | BAC0196\|iclR\|sp\|P16528\|ICLR_ECOLI |
| 14244_chromosome | kexD | *Phytobacter ursingii* | Pu-PT4i | | HINFBD_00495 | BAC0492\|kexD\|tr\|A6TA71\|A6TA71_KLEP7 | 83.367 | 499 | 83 | 0 | 1 | 499 | 539 | 1037 | 0 | 860 | 99 | BAC0492\|kexD\|tr\|A6TA71\|A6TA71_KLEP7 |
| 14244_chromosome | kexD | *Phytobacter ursingii* | Pu-PT4i | | HINFBD_00496 | BAC0492\|kexD\|tr\|A6TA71\|A6TA71_KLEP7 | 88.168 | 524 | 62 | 0 | 1 | 524 | 1 | 524 | 0 | 936 | 98 | BAC0492\|kexD\|tr\|A6TA71\|A6TA71_KLEP7 |
| 14244_chromosome | kpnE | *Phytobacter ursingii* | Pu-PT4i | | HINFBD_00371 | BAC0476\|kpnE\|tr\|C4X7Z3\|C4X7Z3_KLEPN | 80 | 120 | 24 | 0 | 1 | 120 | 1 | 120 | 4.06e-64 | 186 | 100 | BAC0476\|kpnE\|tr\|C4X7Z3\|C4X7Z3_KLEPN |
| 14244_chromosome | kpnF | *Phytobacter ursingii* | Pu-PT4i | | HINFBD_00370 | BAC0477\|kpnF\|tr\|C4X7Z4\|C4X7Z4_KLEPN | 82.569 | 109 | 19 | 0 | 1 | 109 | 1 | 109 | 3.55e-61 | 177 | 100 | BAC0477\|kpnF\|tr\|C4X7Z4\|C4X7Z4_KLEPN |
| 14244_chromosome | kpnO | *Phytobacter ursingii* | Pu-PT4i | | HINFBD_01360 | BAC0529\|kpnO\|tr\|C4XBC3\|C4XBC3_KLEPN | 81.067 | 375 | 59 | 3 | 1 | 373 | 1 | 365 | 0 | 602 | 100 | BAC0529\|kpnO\|tr\|C4XBC3\|C4XBC3_KLEPN |
| 14244_chromosome | marA | *Phytobacter ursingii* | Pu-PT4i | | HINFBD_00287 | BAC0560\|marA\|sp\|P0ACH5\|MARA_ECOLI | 92.126 | 127 | 10 | 0 | 1 | 127 | 1 | 127 | 2,63E-71 | 245 | 100 | BAC0560\|marA\|sp\|P0ACH5\|MARA_ECOLI |
| 14244_chromosome | marR | *Phytobacter ursingii* | Pu-PT4i | | HINFBD_00286 | BAC0561\|marR\|sp\|P27245\|MARR_ECOLI | 87.5 | 144 | 18 | 0 | 11 | 154 | 1 | 144 | 5,68E-79 | 266 | 94 | BAC0561\|marR\|sp\|P27245\|MARR_ECOLI |
| 14244_chromosome | mdfA/cmr | *Phytobacter ursingii* | Pu-PT4i | | HINFBD_04936 | BAC0208\|mdfA/cmr\|sp\|P0AEY8\|MDFA_ECO | 86.308 | 409 | 56 | 0 | 1 | 409 | 1 | 409 | 0 | 713 | 99 | BAC0208\|mdfA/cmr\|sp\|P0AEY8\|MDFA_ECOL |
| 14244_chromosome | mdtB/yegN | *Phytobacter ursingii* | Pu-PT4i | | HINFBD_01246 | BAC0211\|mdtB/yegN\|sp\|P76398\|MDTB_ECO | 89.904 | 1040 | 105 | 0 | 1 | 1040 | 1 | 1040 | 0 | 1832 | 100 | BAC0211\|mdtB/yegN\|sp\|P76398\|MDTB_ECOL |
| 14244_chromosome | mdtC/yegO | *Phytobacter ursingii* | Pu-PT4i | | HINFBD_01247 | BAC0212\|mdtC/yegO\|sp\|P76399\|MDTC_ECO | 89.951 | 1025 | 103 | 0 | 1 | 1025 | 1 | 1025 | 0 | 1828 | 100 | BAC0212\|mdtC/yegO\|sp\|P76399\|MDTC_ECO |
| 14244_chromosome | mdtG/yceE | *Phytobacter ursingii* | Pu-PT4i | | HINFBD_00891 | BAC0215\|mdtG/yceE\|sp\|P25744\|MDTG_ECO | 84.328 | 402 | 60 | 1 | 2 | 403 | 5 | 403 | 0 | 660 | 98 | BAC0215\|mdtG/yceE\|sp\|P25744\|MDTG_ECO |
| 14244_chromosome | mdtK/ydhE | *Phytobacter ursingii* | Pu-PT4i | | HINFBD_00597 | BAC0218\|mdtK/ydhE\|sp\|P37340\|MDTK_ECO | 88.84 | 457 | 51 | 0 | 1 | 457 | 1 | 457 | 0 | 810 | 100 | BAC0218\|mdtK/ydhE\|sp\|P37340\|MDTK_ECOL |
| 14244_chromosome | mgtA | *Phytobacter ursingii* | Pu-PT4i | | HINFBD_03709 | BAC0087\|mgtA\|sp\|P0ABB8\|ATMA_ECOLI | 85.683 | 901 | 126 | 1 | 1 | 901 | 1 | 898 | 0 | 1607 | 100 | BAC0087\|mgtA\|sp\|P0ABB8\|ATMA_ECOLI |
| 14244_chromosome | mntH/yfeP | *Phytobacter ursingii* | Pu-PT4i | | HINFBD_01501 | BAC0251\|mntH/yfeP\|sp\|P0A769\|MNTH_ECO | 89.563 | 412 | 43 | 0 | 1 | 412 | 1 | 412 | 0 | 728 | 100 | BAC0251\|mntH/yfeP\|sp\|P0A769\|MNTH_ECOL |
| 14244_chromosome | mntP/yebN | *Phytobacter ursingii* | Pu-PT4i | | HINFBD_05330 | BAC0252\|mntP/yebN\|sp\|P76264\|MNTP_ECO | 84.409 | 186 | 29 | 0 | 1 | 186 | 1 | 186 | 3,61E-100 | 323 | 99 | BAC0252\|mntP/yebN\|sp\|P76264\|MNTP_ECO |
| 14244_chromosome | mntR | *Phytobacter ursingii* | Pu-PT4i | | HINFBD_04889 | BAC0253\|mntR\|sp\|P0A9F1\|MNTR_ECOLI | 88.235 | 153 | 17 | 1 | 1 | 152 | 1 | 153 | 2.04e-93 | 263 | 97 | BAC0253\|mntR\|sp\|P0A9F1\|MNTR_ECOLI |
| 14244_chromosome | modA | *Phytobacter ursingii* | Pu-PT4i | | HINFBD_04829 | BAC0609\|modA\|sp\|P37329\|MODA_ECOLI | 84.314 | 255 | 40 | 0 | 1 | 255 | 1 | 255 | 2,11E-145 | 443 | 99 | BAC0609\|modA\|sp\|P37329\|MODA_ECOLI |
| 14244_chromosome | modB | *Phytobacter ursingii* | Pu-PT4i | | HINFBD_04830 | BAC0610\|modB\|sp\|P0AF01\|MODB_ECOLI | 92.576 | 229 | 17 | 0 | 1 | 229 | 1 | 229 | 1,09E-125 | 391 | 100 | BAC0610\|modB\|sp\|P0AF01\|MODB_ECOLI |
| 14244_chromosome | modC | *Phytobacter ursingii* | Pu-PT4i | | HINFBD_04831 | BAC0611\|modC\|sp\|P09833\|MODC_ECOLI | 86.364 | 352 | 48 | 0 | 1 | 352 | 1 | 352 | 0 | 588 | 100 | BAC0611\|modC\|sp\|P09833\|MODC_ECOLI |
| 14244_chromosome | ncrA | *Phytobacter ursingii* | Pu-PT4i | | HINFBD_02278 | BAC0698\|ncrA\|tr\|Q1KLR2\|Q1KLR2_SERMA | 82.407 | 432 | 76 | 0 | 1 | 432 | 1 | 432 | 0 | 718 | 100 | BAC0698\|ncrA\|tr\|Q1KLR2\|Q1KLR2_SERMA |
| 14244_chromosome | ncrC | *Phytobacter ursingii* | Pu-PT4i | | HINFBD_02276 | BAC0265\|ncrC\|tr\|D5CKG5\|D5CKG5_ENTCC | 86.649 | 382 | 43 | 2 | 1 | 382 | 1 | 374 | 0 | 683 | 99 | BAC0265\|ncrC\|tr\|D5CKG5\|D5CKG5_ENTCC |
| 14244_chromosome | nfsA | *Phytobacter ursingii* | Pu-PT4i | | HINFBD_04949 | BAC0540\|nfsA\|sp\|P17117\|NFSA_ECOLI | 82.083 | 240 | 43 | 0 | 1 | 240 | 1 | 240 | 1,55E-129 | 402 | 100 | BAC0540\|nfsA\|sp\|P17117\|NFSA_ECOLI |
| 14244_chromosome | nikA | *Phytobacter ursingii* | Pu-PT4i | | HINFBD_03269 | BAC0270\|nikA\|sp\|P33590\|NIKA_ECOLI | 81.071 | 523 | 99 | 0 | 1 | 523 | 2 | 524 | 0 | 896 | 100 | BAC0270\|nikA\|sp\|P33590\|NIKA_ECOLI |
| 14244_chromosome | nikB | *Phytobacter ursingii* | Pu-PT4i | | HINFBD_03268 | BAC0271\|nikB\|sp\|P33591\|NIKB_ECOLI | 83.758 | 314 | 51 | 0 | 1 | 314 | 1 | 314 | 0 | 548 | 100 | BAC0271\|nikB\|sp\|P33591\|NIKB_ECOLI |
| 14244_chromosome | nikC | *Phytobacter ursingii* | Pu-PT4i | | HINFBD_03267 | BAC0272\|nikC\|sp\|P0AFA9\|NIKC_ECOLI | 84.477 | 277 | 43 | 0 | 1 | 277 | 1 | 277 | 2,11E-146 | 447 | 100 | BAC0272\|nikC\|sp\|P0AFA9\|NIKC_ECOLI |
| 14244_chromosome | nikR | *Phytobacter ursingii* | Pu-PT4i | | HINFBD_03264 | BAC0275\|nikR\|sp\|P0A6Z6\|NIKR_ECOLI | 84.848 | 132 | 20 | 0 | 1 | 132 | 1 | 132 | 1,48E-54 | 204 | 89 | BAC0275\|nikR\|sp\|P0A6Z6\|NIKR_ECOLI |
| 14244_chromosome | nirB | *Phytobacter ursingii* | Pu-PT4i | | HINFBD_02277 | BAC0277\|nirB\|tr\|Q6RUG2\|Q6RUG2_KLEOX | 85.393 | 89 | 13 | 0 | 1 | 89 | 1 | 89 | 6,43E-39 | 158 | 100 | BAC0277\|nirB\|tr\|Q6RUG2\|Q6RUG2_KLEOX |
| 14244_chromosome | ostA/lptD | *Phytobacter ursingii* | Pu-PT4i | | HINFBD_03915 | BAC0296\|ostA/lptD\|sp\|P31554\|LPTD_ECOLI | 82.015 | 784 | 137 | 3 | 9 | 788 | 1 | 784 | 0 | 1363 | 99 | BAC0296\|ostA/lptD\|sp\|P31554\|LPTD_ECOLI |
| 14244_chromosome | oxyRkp | *Phytobacter ursingii* | Pu-PT4i | | HINFBD_03222 | BAC0536\|oxyRkp\|tr\|C4WZN6\|C4WZN6_KLE | 97.705 | 305 | 7 | 0 | 1 | 305 | 1 | 305 | 0 | 611 | 100 | BAC0536\|oxyRkp\|tr\|C4WZN6\|C4WZN6_KLEP |
| 14244_chromosome | phoB | *Phytobacter ursingii* | Pu-PT4i | | HINFBD_00754 | BAC0530\|phoB\|tr\|C4X6T6\|C4X6T6_KLEPN | 90.541 | 222 | 21 | 0 | 1 | 222 | 15 | 236 | 3,08E-135 | 415 | 99 | BAC0530\|phoB\|tr\|C4X6T6\|C4X6T6_KLEPN |
| 14244_chromosome | phoR | *Phytobacter ursingii* | Pu-PT4i | | HINFBD_00755 | BAC0531\|phoR\|tr\|C4X6T5\|C4X6T5_KLEPN | 80.962 | 478 | 90 | 1 | 1 | 477 | 5 | 482 | 0 | 821 | 99 | BAC0531\|phoR\|tr\|C4X6T5\|C4X6T5_KLEPN |
| 14244_chromosome | pitA | *Phytobacter ursingii* | Pu-PT4i | | HINFBD_02756 | BAC0312\|pitA\|sp\|P0AFJ7\|PITA_ECOLI | 85.571 | 499 | 71 | 1 | 1 | 498 | 1 | 499 | 0 | 845 | 100 | BAC0312\|pitA\|sp\|P0AFJ7\|PITA_ECOLI |
| 14244_chromosome | pstA | *Phytobacter ursingii* | Pu-PT4i | | HINFBD_03067 | BAC0315\|pstA\|sp\|P07654\|PSTA_ECOLI | 91.186 | 295 | 26 | 0 | 1 | 295 | 1 | 295 | 0 | 541 | 100 | BAC0315\|pstA\|sp\|P07654\|PSTA_ECOLI |
| 14244_chromosome | pstB | *Phytobacter ursingii* | Pu-PT4i | | HINFBD_03066 | BAC0316\|pstB\|sp\|P0AAH0\|PSTB_ECOLI | 97.276 | 257 | 7 | 0 | 1 | 257 | 1 | 257 | 0 | 526 | 100 | BAC0316\|pstB\|sp\|P0AAH0\|PSTB_ECOLI |
| 14244_chromosome | pstC | *Phytobacter ursingii* | Pu-PT4i | | HINFBD_03068 | BAC0317\|pstC\|sp\|P0AGH8\|PSTC_ECOLI | 94.671 | 319 | 17 | 0 | 1 | 319 | 1 | 319 | 0 | 593 | 100 | BAC0317\|pstC\|sp\|P0AGH8\|PSTC_ECOLI |
| 14244_chromosome | pstS | *Phytobacter ursingii* | Pu-PT4i | | HINFBD_03069 | BAC0318\|pstS\|sp\|P0AG82\|PSTS_ECOLI | 87.861 | 346 | 42 | 0 | 1 | 346 | 1 | 346 | 0 | 602 | 100 | BAC0318\|pstS\|sp\|P0AG82\|PSTS_ECOLI |
| 14244_chromosome | rcnR/yohL | *Phytobacter ursingii* | Pu-PT4i | | HINFBD_01638 | BAC0332\|rcnR/yohL\|sp\|P64530\|RCNR_ECO | 87.778 | 90 | 11 | 0 | 1 | 90 | 1 | 90 | 2,35E-39 | 161 | 100 | BAC0332\|rcnR/yohL\|sp\|P64530\|RCNR_ECOL |
| 14244_chromosome | robA | *Phytobacter ursingii* | Pu-PT4i | | HINFBD_03851 | BAC0334\|robA\|sp\|P0ACI0\|ROB_ECOLI | 82.007 | 289 | 52 | 0 | 1 | 289 | 1 | 289 | 0 | 498 | 100 | BAC0334\|robA\|sp\|P0ACI0\|ROB_ECOLI |
| 14244_chromosome | rpoS | *Phytobacter ursingii* | Pu-PT4i | | HINFBD_01857 | BAC0335\|rpoS\|sp\|P35540\|RPOS_SHIFL | 98.788 | 330 | 4 | 0 | 1 | 330 | 1 | 330 | 0 | 652 | 100 | BAC0335\|rpoS\|sp\|P35540\|RPOS_SHIFL |
| 14244_chromosome | smdA | *Phytobacter ursingii* | Pu-PT4i | | HINFBD_04319 | BAC0353\|smdA\|tr\|A7VN01\|A7VN01_SERMA | 81.431 | 587 | 109 | 0 | 1 | 587 | 1 | 587 | 0 | 954 | 100 | BAC0353\|smdA\|tr\|A7VN01\|A7VN01_SERMA |
| 14244_chromosome | sodA | *Phytobacter ursingii* | Pu-PT4i | | HINFBD_03171 | BAC0368\|sodA\|sp\|P00448\|SODM_ECOLI | 97.087 | 206 | 6 | 0 | 1 | 206 | 1 | 206 | 1,32E-136 | 417 | 100 | BAC0368\|sodA\|sp\|P00448\|SODM_ECOLI |
| 14244_chromosome | sodB | *Phytobacter ursingii* | Pu-PT4i | | HINFBD_00585 | BAC0707\|sodB\|sp\|P0AGD3\|SODF_ECOLI | 90.674 | 193 | 18 | 0 | 1 | 193 | 1 | 193 | 4.61e-133 | 366 | 100 | BAC0707\|sodB\|sp\|P0AGD3\|SODF_ECOLI |
| 14244_chromosome | soxR | *Phytobacter ursingii* | Pu-PT4i | | HINFBD_03532 | BAC0370\|soxR\|sp\|P0ACS2\|SOXR_ECOLI | 90.132 | 152 | 15 | 0 | 1 | 152 | 1 | 152 | 3.24e-102 | 285 | 100 | BAC0370\|soxR\|sp\|P0ACS2\|SOXR_ECOLI |
| 14244_chromosome | soxS | *Phytobacter ursingii* | Pu-PT4i | | HINFBD_03531 | BAC0371\|soxS\|sp\|P0A9E2\|SOXS_ECOLI | 90.476 | 105 | 10 | 0 | 1 | 105 | 1 | 105 | 4.9e-69 | 197 | 98 | BAC0371\|soxS\|sp\|P0A9E2\|SOXS_ECOLI |
| 14244_chromosome | sugE | *Phytobacter ursingii* | Pu-PT4i | | HINFBD_03592 | BAC0378\|sugE\|sp\|P69937\|SUGE_ECOLI | 87.5 | 104 | 13 | 0 | 1 | 104 | 1 | 104 | 2.53e-59 | 172 | 99 | BAC0378\|sugE\|sp\|P69937\|SUGE_ECOLI |
| 14244_chromosome | tolC | *Phytobacter ursingii* | Pu-PT4i | | HINFBD_02229 | BAC0393\|tolC\|sp\|P02930\|TOLC_ECOLI | 86.57 | 484 | 61 | 2 | 1 | 480 | 1 | 484 | 0 | 822 | 99 | BAC0393\|tolC\|sp\|P02930\|TOLC_ECOLI |
| 14244_chromosome | ychH | *Phytobacter ursingii* | Pu-PT4i | | HINFBD_05592 | BAC0434\|ychH\|sp\|P0AB49\|YCHH_ECOLI | 86.957 | 92 | 11 | 1 | 1 | 91 | 1 | 92 | 1,89E-30 | 139 | 100 | BAC0434\|ychH\|sp\|P0AB49\|YCHH_ECOLI |
| 14244_chromosome | yieF | *Phytobacter ursingii* | Pu-PT4i | | HINFBD_03060 | BAC0541\|yieF\|sp\|P0AGE6\|YIEF_ECOLI | 83.422 | 187 | 31 | 0 | 1 | 187 | 1 | 187 | 8,88E-103 | 327 | 99 | BAC0541\|yieF\|sp\|P0AGE6\|YIEF_ECOLI |
| 14244_chromosome | zntR/yhdM | *Phytobacter ursingii* | Pu-PT4i | | HINFBD_02562 | BAC0462\|zntR/yhdM\|sp\|P0ACS5\|ZNTR_ECO | 86.429 | 140 | 19 | 0 | 1 | 140 | 1 | 140 | 8.27e-91 | 255 | 99 | BAC0462\|zntR/yhdM\|sp\|P0ACS5\|ZNTR_ECO |
| 14244_chromosome | znuB/yebI | *Phytobacter ursingii* | Pu-PT4i | | HINFBD_05284 | BAC0464\|znuB/yebI\|sp\|P39832\|ZNUB_ECOL | 92.337 | 261 | 20 | 0 | 1 | 261 | 1 | 261 | 7,69E-158 | 475 | 100 | BAC0464\|znuB/yebI\|sp\|P39832\|ZNUB_ECOLI |
| 14244_chromosome | znuC/yebM | *Phytobacter ursingii* | Pu-PT4i | | HINFBD_05285 | BAC0465\|znuC/yebM\|sp\|P0A9X1\|ZNUC_EC | 88 | 250 | 30 | 0 | 1 | 250 | 1 | 250 | 6,78E-149 | 449 | 99 | BAC0465\|znuC/yebM\|sp\|P0A9X1\|ZNUC_ECO |
| 14244_chromosome | zraR/hydH | *Phytobacter ursingii* | Pu-PT4i | | HINFBD_03448 | BAC0467\|zraR/hydH\|sp\|P14375\|ZRAR_ECO | 82.432 | 444 | 74 | 2 | 1 | 443 | 1 | 441 | 0 | 736 | 100 | BAC0467\|zraR/hydH\|sp\|P14375\|ZRAR_ECOL |
| 14244_chromosome | zupT/ygiE | *Phytobacter ursingii* | Pu-PT4i | | HINFBD_02233 | BAC0469\|zupT/ygiE\|sp\|P0A8H3\|ZUPT_ECO | 88.803 | 259 | 27 | 1 | 1 | 259 | 1 | 257 | 1,59E-140 | 431 | 100 | BAC0469\|zupT/ygiE\|sp\|P0A8H3\|ZUPT_ECOL |
| 14244_chromosome | zur/yjbK | *Phytobacter ursingii* | Pu-PT4i | | HINFBD_03514 | BAC0470\|zur/yjbK\|sp\|P0AC51\|ZUR_ECOLI | 88.304 | 171 | 20 | 0 | 1 | 171 | 1 | 171 | 1.9e-114 | 317 | 100 | BAC0470\|zur/yjbK\|sp\|P0AC51\|ZUR_ECOLI |
| 14244_plasmid_AA831 | arsA | *Phytobacter ursingii* | Pu-PT4i | 43 | HCGDON_0099 | BAC0030\|arsA\|sp\|P52145\|ARSA2_ECOLX | 99.142 | 583 | 5 | 0 | 1 | 583 | 1 | 583 | 0 | 1181 | 100 | BAC0030\|arsA\|sp\|P52145\|ARSA2_ECOLX |
| 14244_plasmid_AA831 | arsB | *Phytobacter ursingii* | Pu-PT4i | 43 | HCGDON_0100 | BAC0576\|arsB\|sp\|P52146\|ARSB2_ECOLX | 99.534 | 429 | 2 | 0 | 1 | 429 | 1 | 429 | 0 | 822 | 100 | BAC0576\|arsB\|sp\|P52146\|ARSB2_ECOLX |
| 14244_plasmid_AA831 | arsC | *Phytobacter ursingii* | Pu-PT4i | 43 | HCGDON_0101 | BAC0583\|arsC\|sp\|P52147\|ARSC2_ECOLX | 99.291 | 141 | 1 | 0 | 1 | 141 | 1 | 141 | 1.43e-102 | 285 | 100 | BAC0583\|arsC\|sp\|P52147\|ARSC2_ECOLX |
| 14244_plasmid_AA831 | arsD | *Phytobacter ursingii* | Pu-PT4i | 43 | HCGDON_0098 | BAC0587\|arsD\|sp\|P52148\|ARSD2_ECOLX | 98.333 | 120 | 2 | 0 | 1 | 120 | 1 | 120 | 1,76E-71 | 245 | 100 | BAC0587\|arsD\|sp\|P52148\|ARSD2_ECOLX |

| | | | | | | | | | | | | | | | | | | |
|---|---|---|---|---|---|---|---|---|---|---|---|---|---|---|---|---|---|---|
| 14244_plasmid_AA831 | arsR | *Phytobacter ursingii* | Pu-PT4i | 43 | HCGDON_0097 | BAC0591\|arsR\|sp\|P52144\|ARSR2_ECOLX | 100 | 117 | 0 | 0 | 1 | 117 | 1 | 117 | 2.09e-84 | 237 | 100 | BAC0591\|arsR\|sp\|P52144\|ARSR2_ECOLX |
| 14244_plasmid_AA831 | merA | *Phytobacter ursingii* | Pu-PT4i | 43 | HCGDON_0076 | sp\|P94702\|MERA_ENTAG | 99.643 | 561 | 2 | 0 | 1 | 561 | 1 | 561 | 0 | 1133 | 100 | sp\|P94702\|MERA_ENTAG |
| 14244_plasmid_AA831 | merC | *Phytobacter ursingii* | Pu-PT4i | 43 | HCGDON_0075 | BAC0664\|merC\|tr\|O66048\|O66048_PSEST | 80.142 | 141 | 28 | 0 | 1 | 141 | 1 | 141 | 2,01E-63 | 226 | 100 | BAC0664\|merC\|tr\|O66048\|O66048_PSEST |
| 14244_plasmid_AA831 | merD | *Phytobacter ursingii* | Pu-PT4i | 43 | HCGDON_0077 | sp\|P0A2Q7\|MERD_ENTAG | 100 | 121 | 0 | 0 | 1 | 121 | 1 | 121 | 1.72e-83 | 235 | 100 | sp\|P0A2Q7\|MERD_ENTAG |
| 14244_plasmid_AA831 | merE | *Phytobacter ursingii* | Pu-PT4i | 43 | HCGDON_0078 | BAC0672\|merE\|tr\|Q79BE4\|Q79BE4_PSEST | 96.154 | 78 | 3 | 0 | 1 | 78 | 1 | 78 | 2,00E-51 | 150 | 100 | BAC0672\|merE\|tr\|Q79BE4\|Q79BE4_PSEST |
| 14244_plasmid_AA831 | merP | *Phytobacter ursingii* | Pu-PT4i | 43 | HCGDON_0074 | sp\|P0A218\|MERP_ENTCL | 100 | 91 | 0 | 0 | 1 | 91 | 1 | 91 | 9,90E-49 | 182 | 100 | sp\|P0A218\|MERP_ENTCL |
| 14244_plasmid_AA831 | merR | *Phytobacter ursingii* | Pu-PT4i | 43 | HCGDON_0072 | BAC0689\|merR\|tr\|Q934S8\|Q934S8_THIFE | 88.742 | 151 | 17 | 0 | 1 | 151 | 1 | 151 | 1.76e-98 | 275 | 100 | BAC0689\|merR\|tr\|Q934S8\|Q934S8_THIFE |
| 14244_plasmid_AA831 | merT | *Phytobacter ursingii* | Pu-PT4i | 43 | HCGDON_0073 | sp\|P94700\|MERT_ENTAG | 100 | 126 | 0 | 0 | 1 | 126 | 1 | 126 | 2,49E-73 | 250 | 100 | sp\|P94700\|MERT_ENTAG |
| 14244_plasmid_AA831 | pcoA | *Phytobacter ursingii* | Pu-PT4i | 43 | HCGDON_0148 | BAC0303\|pcoA\|sp\|Q47452\|PCOA_ECOLX | 100 | 605 | 0 | 0 | 1 | 605 | 1 | 605 | 0 | 1255 | 100 | BAC0303\|pcoA\|sp\|Q47452\|PCOA_ECOLX |
| 14244_plasmid_AA831 | pcoB | *Phytobacter ursingii* | Pu-PT4i | 43 | HCGDON_0147 | BAC0304\|pcoB\|sp\|Q47453\|PCOB_ECOLX | 99.662 | 296 | 1 | 0 | 1 | 296 | 1 | 296 | 0 | 607 | 100 | BAC0304\|pcoB\|sp\|Q47453\|PCOB_ECOLX |
| 14244_plasmid_AA831 | pcoC | *Phytobacter ursingii* | Pu-PT4i | 43 | HCGDON_0146 | BAC0305\|pcoC\|sp\|Q47454\|PCOC_ECOLX | 100 | 126 | 0 | 0 | 1 | 126 | 1 | 126 | 1,04E-75 | 256 | 100 | BAC0305\|pcoC\|sp\|Q47454\|PCOC_ECOLX |
| 14244_plasmid_AA831 | pcoD | *Phytobacter ursingii* | Pu-PT4i | 43 | HCGDON_0145 | BAC0306\|pcoD\|sp\|Q47455\|PCOD_ECOLX | 100 | 309 | 0 | 0 | 1 | 309 | 1 | 309 | 0 | 612 | 100 | BAC0306\|pcoD\|sp\|Q47455\|PCOD_ECOLX |
| 14244_plasmid_AA831 | pcoE | *Phytobacter ursingii* | Pu-PT4i | 43 | HCGDON_0142 | BAC0307\|pcoE\|sp\|Q47459\|PCOE_ECOLX | 90.972 | 144 | 13 | 0 | 1 | 144 | 1 | 144 | 1.94e-83 | 237 | 100 | BAC0307\|pcoE\|sp\|Q47459\|PCOE_ECOLX |
| 14244_plasmid_AA831 | pcoR | *Phytobacter ursingii* | Pu-PT4i | 43 | HCGDON_0144 | BAC0308\|pcoR\|sp\|Q47456\|PCOR_ECOLX | 100 | 226 | 0 | 0 | 1 | 226 | 1 | 226 | 6,75E-153 | 457 | 100 | BAC0308\|pcoR\|sp\|Q47456\|PCOR_ECOLX |
| 14244_plasmid_AA831 | pcoS | *Phytobacter ursingii* | Pu-PT4i | 43 | HCGDON_0143 | BAC0309\|pcoS\|sp\|Q47457\|PCOS_ECOLX | 98.712 | 466 | 6 | 0 | 1 | 466 | 1 | 466 | 0 | 945 | 100 | BAC0309\|pcoS\|sp\|Q47457\|PCOS_ECOLX |
| 14244_plasmid_AA831 | silA | *Phytobacter ursingii* | Pu-PT4i | 43 | HCGDON_0002 | BAC0341\|silA\|sp\|Q9ZHC9\|SILA_SALTM | 99.141 | 1048 | 9 | 0 | 1 | 1048 | 1 | 1048 | 0 | 2103 | 100 | BAC0341\|silA\|sp\|Q9ZHC9\|SILA_SALTM |
| 14244_plasmid_AA831 | silB | *Phytobacter ursingii* | Pu-PT4i | 43 | HCGDON_0003 | BAC0342\|silB\|sp\|Q9ZHD0\|SILB_SALTM | 96.047 | 430 | 17 | 0 | 1 | 430 | 1 | 430 | 0 | 857 | 100 | BAC0342\|silB\|sp\|Q9ZHD0\|SILB_SALTM |
| 14244_plasmid_AA831 | silC | *Phytobacter ursingii* | Pu-PT4i | 43 | HCGDON_0005 | BAC0343\|silC\|sp\|Q9ZHD2\|SILC_SALTM | 96.746 | 461 | 15 | 0 | 1 | 461 | 1 | 461 | 0 | 908 | 100 | BAC0343\|silC\|sp\|Q9ZHD2\|SILC_SALTM |
| 14244_plasmid_AA831 | silE | *Phytobacter ursingii* | Pu-PT4i | 43 | HCGDON_0008 | BAC0344\|silE\|sp\|Q9Z4N3\|SILE_SALTM | 86.014 | 143 | 20 | 0 | 1 | 143 | 1 | 143 | 3,92E-72 | 248 | 100 | BAC0344\|silE\|sp\|Q9Z4N3\|SILE_SALTM |
| 14244_plasmid_AA831 | silF | *Phytobacter ursingii* | Pu-PT4i | 43 | HCGDON_0004 | tr\|R4WBT7\|R4WBT7_KLEPN | 97.436 | 117 | 3 | 0 | 1 | 117 | 1 | 117 | 1.37e-82 | 232 | 100 | tr\|R4WBT7\|R4WBT7_KLEPN |
| 14244_plasmid_AA831 | silP | *Phytobacter ursingii* | Pu-PT4i | 43 | HCGDON_0153 | BAC0346\|silP\|sp\|Q9ZHC7\|SILP_SALTM | 98.403 | 814 | 12 | 1 | 1 | 813 | 11 | 824 | 0 | 1629 | 100 | BAC0346\|silP\|sp\|Q9ZHC7\|SILP_SALTM |
| 14244_plasmid_AA831 | silR | *Phytobacter ursingii* | Pu-PT4i | 43 | HCGDON_0006 | BAC0347\|silR\|sp\|Q9ZHD3\|SILR_SALTM | 92.982 | 228 | 14 | 2 | 1 | 226 | 1 | 228 | 1,07E-136 | 419 | 100 | BAC0347\|silR\|sp\|Q9ZHD3\|SILR_SALTM |
| 14244_plasmid_AA831 | silS | *Phytobacter ursingii* | Pu-PT4i | 43 | HCGDON_0007 | BAC0348\|silS\|sp\|Q9ZHD4\|SILS_SALTM | 91.498 | 494 | 38 | 3 | 1 | 490 | 1 | 494 | 0 | 907 | 99 | BAC0348\|silS\|sp\|Q9ZHD4\|SILS_SALTM |
| 1433_plasmid_0 | pcoA | *Phytobacter ursingii* | Pu-PT4f | 25 | LLPHKJ_012 | BAC0303\|pcoA\|sp\|Q47452\|PCOA_ECOLX | 100 | 430 | 0 | 0 | 1 | 430 | 176 | 605 | 0 | 894 | 100 | BAC0303\|pcoA\|sp\|Q47452\|PCOA_ECOLX |
| 1433_plasmid_0 | pcoB | *Phytobacter ursingii* | Pu-PT4f | 25 | LLPHKJ_011 | BAC0304\|pcoB\|sp\|Q47453\|PCOB_ECOLX | 99.662 | 296 | 1 | 0 | 1 | 296 | 1 | 296 | 0 | 607 | 100 | BAC0304\|pcoB\|sp\|Q47453\|PCOB_ECOLX |
| 1433_plasmid_0 | pcoC | *Phytobacter ursingii* | Pu-PT4f | 25 | LLPHKJ_010 | BAC0305\|pcoC\|sp\|Q47454\|PCOC_ECOLX | 100 | 126 | 0 | 0 | 1 | 126 | 1 | 126 | 1,04E-75 | 256 | 100 | BAC0305\|pcoC\|sp\|Q47454\|PCOC_ECOLX |
| 1433_plasmid_0 | pcoD | *Phytobacter ursingii* | Pu-PT4f | 25 | LLPHKJ_009 | BAC0306\|pcoD\|sp\|Q47455\|PCOD_ECOLX | 100 | 309 | 0 | 0 | 1 | 309 | 1 | 309 | 0 | 612 | 100 | BAC0306\|pcoD\|sp\|Q47455\|PCOD_ECOLX |
| 1433_plasmid_0 | pcoE | *Phytobacter ursingii* | Pu-PT4f | 25 | LLPHKJ_006 | BAC0307\|pcoE\|sp\|Q47459\|PCOE_ECOLX | 90.972 | 144 | 13 | 0 | 1 | 144 | 1 | 144 | 1.94e-83 | 237 | 100 | BAC0307\|pcoE\|sp\|Q47459\|PCOE_ECOLX |
| 1433_plasmid_0 | pcoR | *Phytobacter ursingii* | Pu-PT4f | 25 | LLPHKJ_008 | BAC0308\|pcoR\|sp\|Q47456\|PCOR_ECOLX | 100 | 226 | 0 | 0 | 1 | 226 | 1 | 226 | 6,75E-153 | 457 | 100 | BAC0308\|pcoR\|sp\|Q47456\|PCOR_ECOLX |
| 1433_plasmid_0 | pcoS | *Phytobacter ursingii* | Pu-PT4f | 25 | LLPHKJ_007 | BAC0309\|pcoS\|sp\|Q47457\|PCOS_ECOLX | 98.661 | 448 | 6 | 0 | 1 | 448 | 19 | 466 | 0 | 911 | 100 | BAC0309\|pcoS\|sp\|Q47457\|PCOS_ECOLX |
| 1433_plasmid_0 | silA | *Phytobacter ursingii* | Pu-PT4f | 25 | LLPHKJ_020 | BAC0341\|silA\|sp\|Q9ZHC9\|SILA_SALTM | 99.141 | 1048 | 9 | 0 | 1 | 1048 | 1 | 1048 | 0 | 2103 | 100 | BAC0341\|silA\|sp\|Q9ZHC9\|SILA_SALTM |
| 1433_plasmid_0 | silB | *Phytobacter ursingii* | Pu-PT4f | 25 | LLPHKJ_021 | BAC0342\|silB\|sp\|Q9ZHD0\|SILB_SALTM | 96.543 | 376 | 13 | 0 | 1 | 376 | 55 | 430 | 0 | 754 | 100 | BAC0342\|silB\|sp\|Q9ZHD0\|SILB_SALTM |
| 1433_plasmid_0 | silC | *Phytobacter ursingii* | Pu-PT4f | 25 | LLPHKJ_023 | BAC0343\|silC\|sp\|Q9ZHD2\|SILC_SALTM | 96.746 | 461 | 15 | 0 | 1 | 461 | 1 | 461 | 0 | 908 | 100 | BAC0343\|silC\|sp\|Q9ZHD2\|SILC_SALTM |
| 1433_plasmid_0 | silP | *Phytobacter ursingii* | Pu-PT4f | 25 | LLPHKJ_018 | BAC0346\|silP\|sp\|Q9ZHC7\|SILP_SALTM | 98.544 | 824 | 11 | 1 | 1 | 823 | 1 | 824 | 0 | 1652 | 100 | BAC0346\|silP\|sp\|Q9ZHC7\|SILP_SALTM |
| 1433_plasmid_0 | silR | *Phytobacter ursingii* | Pu-PT4f | 25 | LLPHKJ_025 | BAC0347\|silR\|sp\|Q9ZHD3\|SILR_SALTM | 92.021 | 188 | 13 | 2 | 1 | 186 | 41 | 228 | 3,79E-106 | 340 | 100 | BAC0347\|silR\|sp\|Q9ZHD3\|SILR_SALTM |
| 1433_plasmid_0 | silS | *Phytobacter ursingii* | Pu-PT4f | 25 | LLPHKJ_026 | BAC0348\|silS\|sp\|Q9ZHD4\|SILS_SALTM | 91.498 | 494 | 38 | 3 | 1 | 490 | 1 | 494 | 0 | 907 | 99 | BAC0348\|silS\|sp\|Q9ZHD4\|SILS_SALTM |
| 1433_plasmid_1 | merA | *Phytobacter ursingii* | Pu-PT4f | 26 | BNCKJA_029 | sp\|P94702\|MERA_ENTAG | 99.643 | 561 | 2 | 0 | 1 | 561 | 1 | 561 | 0 | 1133 | 100 | sp\|P94702\|MERA_ENTAG |
| 1433_plasmid_1 | merC | *Phytobacter ursingii* | Pu-PT4f | 26 | BNCKJA_028 | BAC0664\|merC\|tr\|O66048\|O66048_PSEST | 80.142 | 141 | 28 | 0 | 1 | 141 | 1 | 141 | 2,01E-63 | 226 | 100 | BAC0664\|merC\|tr\|O66048\|O66048_PSEST |
| 1433_plasmid_1 | merD | *Phytobacter ursingii* | Pu-PT4f | 26 | BNCKJA_030 | sp\|P0A2Q7\|MERD_ENTAG | 100 | 121 | 0 | 0 | 1 | 121 | 1 | 121 | 1.72e-83 | 235 | 100 | sp\|P0A2Q7\|MERD_ENTAG |
| 1433_plasmid_1 | merE | *Phytobacter ursingii* | Pu-PT4f | 26 | BNCKJA_031 | BAC0672\|merE\|tr\|Q79BE4\|Q79BE4_PSEST | 96.154 | 78 | 3 | 0 | 1 | 78 | 1 | 78 | 2,00E-51 | 150 | 100 | BAC0672\|merE\|tr\|Q79BE4\|Q79BE4_PSEST |
| 1433_plasmid_1 | merP | *Phytobacter ursingii* | Pu-PT4f | 26 | BNCKJA_027 | sp\|P0A218\|MERP_ENTCL | 100 | 91 | 0 | 0 | 1 | 91 | 1 | 91 | 9,90E-49 | 182 | 100 | sp\|P0A218\|MERP_ENTCL |
| 1433_plasmid_1 | merR | *Phytobacter ursingii* | Pu-PT4f | 26 | BNCKJA_025 | BAC0689\|merR\|tr\|Q934S8\|Q934S8_THIFE | 88.742 | 151 | 17 | 0 | 1 | 151 | 1 | 151 | 1.76e-98 | 275 | 100 | BAC0689\|merR\|tr\|Q934S8\|Q934S8_THIFE |
| 1433_plasmid_1 | merT | *Phytobacter ursingii* | Pu-PT4f | 26 | BNCKJA_026 | sp\|P94700\|MERT_ENTAG | 100 | 126 | 0 | 0 | 1 | 126 | 1 | 126 | 2,49E-73 | 250 | 100 | sp\|P94700\|MERT_ENTAG |
| 1433_chromosome | acrA | *Phytobacter ursingii* | Pu-PT4f | | BGNIIN_02567 | BAC0005\|acrA\|sp\|P0AE06\|ACRA_ECOLI | 84.962 | 399 | 58 | 1 | 1 | 399 | 1 | 397 | 0 | 650 | 100 | BAC0005\|acrA\|sp\|P0AE06\|ACRA_ECOLI |
| 1433_chromosome | acrB | *Phytobacter ursingii* | Pu-PT4f | | BGNIIN_02566 | BAC0006\|acrB\|sp\|P31224\|ACRB_ECOLI | 89.418 | 1049 | 111 | 0 | 1 | 1049 | 1 | 1049 | 0 | 1913 | 100 | BAC0006\|acrB\|sp\|P31224\|ACRB_ECOLI |
| 1433_chromosome | acrD | *Phytobacter ursingii* | Pu-PT4f | | BGNIIN_04044 | BAC0563\|acrD\|tr\|Q8ZN77\|Q8ZN77_SALTY | 90.531 | 1035 | 98 | 0 | 1 | 1035 | 1 | 1035 | 0 | 1940 | 99 | BAC0563\|acrD\|tr\|Q8ZN77\|Q8ZN77_SALTY |
| 1433_chromosome | actP/yjcG | *Phytobacter ursingii* | Pu-PT4f | | BGNIIN_04958 | BAC0564\|actP/yjcG\|sp\|P32705\|ACTP_ECOL | 91.075 | 549 | 49 | 0 | 1 | 549 | 1 | 549 | 0 | 1011 | 100 | BAC0564\|actP/yjcG\|sp\|P32705\|ACTP_ECOLI |
| 1433_chromosome | arsA | *Phytobacter ursingii* | Pu-PT4f | | BGNIIN_03074 | BAC0030\|arsA\|sp\|P52145\|ARSA2_ECOLX | 99.142 | 583 | 5 | 0 | 1 | 583 | 1 | 583 | 0 | 1181 | 100 | BAC0030\|arsA\|sp\|P52145\|ARSA2_ECOLX |
| 1433_chromosome | arsB | *Phytobacter ursingii* | Pu-PT4f | | BGNIIN_03073 | BAC0576\|arsB\|sp\|P52146\|ARSB2_ECOLX | 99.534 | 429 | 2 | 0 | 1 | 429 | 1 | 429 | 0 | 822 | 100 | BAC0576\|arsB\|sp\|P52146\|ARSB2_ECOLX |
| 1433_chromosome | arsC | *Phytobacter ursingii* | Pu-PT4f | | BGNIIN_03072 | BAC0583\|arsC\|sp\|P52147\|ARSC2_ECOLX | 99.291 | 141 | 1 | 0 | 1 | 141 | 1 | 141 | 1.43e-102 | 285 | 100 | BAC0583\|arsC\|sp\|P52147\|ARSC2_ECOLX |
| 1433_chromosome | arsD | *Phytobacter ursingii* | Pu-PT4f | | BGNIIN_03075 | BAC0587\|arsD\|sp\|P52148\|ARSD2_ECOLX | 98.333 | 120 | 2 | 0 | 1 | 120 | 1 | 120 | 1,76E-71 | 245 | 100 | BAC0587\|arsD\|sp\|P52148\|ARSD2_ECOLX |
| 1433_chromosome | arsR | *Phytobacter ursingii* | Pu-PT4f | | BGNIIN_03076 | BAC0591\|arsR\|sp\|P52144\|ARSR2_ECOLX | 100 | 117 | 0 | 0 | 1 | 117 | 1 | 117 | 2.09e-84 | 237 | 100 | BAC0591\|arsR\|sp\|P52144\|ARSR2_ECOLX |
| 1433_chromosome | baeR | *Phytobacter ursingii* | Pu-PT4f | | BGNIIN_01172 | BAC0039\|baeR\|sp\|P69228\|BAER_ECOLI | 93.333 | 240 | 16 | 0 | 1 | 240 | 1 | 240 | 1,82E-151 | 457 | 100 | BAC0039\|baeR\|sp\|P69228\|BAER_ECOLI |
| 1433_chromosome | bcr | *Phytobacter ursingii* | Pu-PT4f | | BGNIIN_02037 | BAC0041\|bcr\|sp\|P28246\|BCR_ECOLI | 86.364 | 396 | 54 | 0 | 1 | 396 | 1 | 396 | 0 | 663 | 99 | BAC0041\|bcr\|sp\|P28246\|BCR_ECOLI |
| 1433_chromosome | bhsA/ycfR/com | *Phytobacter ursingii* | Pu-PT4f | | BGNIIN_03403 | BAC0049\|bhsA/ycfR/comC\|sp\|P0AB40\|BHSA | 81.176 | 85 | 16 | 0 | 1 | 85 | 1 | 85 | 8.06e-48 | 142 | 100 | BAC0049\|bhsA/ycfR/comC\|sp\|P0AB40\|BHSA_ |
| 1433_chromosome | copA | *Phytobacter ursingii* | Pu-PT4f | | BGNIIN_00834 | BAC0725\|copA\|sp\|Q59385\|COPA_ECOLI | 84.892 | 834 | 125 | 1 | 1 | 833 | 1 | 834 | 0 | 1397 | 100 | BAC0725\|copA\|sp\|Q59385\|COPA_ECOLI |
| 1433_chromosome | corA | *Phytobacter ursingii* | Pu-PT4f | | BGNIIN_02892 | BAC0641\|corA\|sp\|P0A2R8\|CORA_SALTY | 95.253 | 316 | 15 | 0 | 1 | 316 | 1 | 316 | 0 | 616 | 100 | BAC0641\|corA\|sp\|P0A2R8\|CORA_SALTY |
| 1433_chromosome | corC | *Phytobacter ursingii* | Pu-PT4f | | BGNIIN_02293 | BAC0088\|corC\|sp\|P0A2L3\|CORC_SALTY | 94.178 | 292 | 16 | 1 | 1 | 291 | 1 | 292 | 0 | 529 | 100 | BAC0088\|corC\|sp\|P0A2L3\|CORC_SALTY |
| 1433_chromosome | corD | *Phytobacter ursingii* | Pu-PT4f | | BGNIIN_02869 | BAC0644\|corD\|sp\|Q56017\|APAG_SALTY | 85.6 | 125 | 18 | 0 | 1 | 125 | 1 | 125 | 1,25E-61 | 221 | 100 | BAC0644\|corD\|sp\|Q56017\|APAG_SALTY |
| 1433_chromosome | cpxA | *Phytobacter ursingii* | Pu-PT4f | | BGNIIN_01851 | BAC0532\|cpxA\|tr\|C4WZK5\|C4WZK5_KLEPN | 94.092 | 457 | 27 | 0 | 1 | 457 | 1 | 457 | 0 | 817 | 100 | BAC0532\|cpxA\|tr\|C4WZK5\|C4WZK5_KLEPN |
| 1433_chromosome | cpxR | *Phytobacter ursingii* | Pu-PT4f | | BGNIIN_01852 | BAC0533\|cpxR\|tr\|C4WZK6\|C4WZK6_KLEPN | 96.121 | 232 | 9 | 0 | 1 | 232 | 1 | 232 | 4.62e-155 | 425 | 100 | BAC0533\|cpxR\|tr\|C4WZK6\|C4WZK6_KLEPN |
| 1433_chromosome | cueR/ybbI | *Phytobacter ursingii* | Pu-PT4f | | BGNIIN_00833 | BAC0105\|cueR/ybbI\|sp\|P0A9G4\|CUER_ECO | 85.075 | 134 | 20 | 0 | 1 | 134 | 1 | 134 | 9,91E-72 | 244 | 96 | BAC0105\|cueR/ybbI\|sp\|P0A9G4\|CUER_ECOL |
| 1433_chromosome | cutE/lnt | *Phytobacter ursingii* | Pu-PT4f | | BGNIIN_02294 | BAC0115\|cutE/lnt\|sp\|P23930\|LNT_ECOLI | 83.953 | 511 | 82 | 0 | 1 | 511 | 1 | 511 | 0 | 886 | 99 | BAC0115\|cutE/lnt\|sp\|P23930\|LNT_ECOLI |
| 1433_chromosome | dsbA | *Phytobacter ursingii* | Pu-PT4f | | BGNIIN_01786 | BAC0136\|dsbA\|sp\|P0AEG4\|DSBA_ECOLI | 81.25 | 208 | 38 | 1 | 1 | 207 | 1 | 208 | 5.45e-131 | 362 | 100 | BAC0136\|dsbA\|sp\|P0AEG4\|DSBA_ECOLI |
| 1433_chromosome | dsbB | *Phytobacter ursingii* | Pu-PT4f | | BGNIIN_01494 | BAC0137\|dsbB\|sp\|P0A6M2\|DSBB_ECOLI | 81.818 | 176 | 32 | 0 | 1 | 176 | 1 | 176 | 2.84e-111 | 310 | 100 | BAC0137\|dsbB\|sp\|P0A6M2\|DSBB_ECOLI |
| 1433_chromosome | dsbC | *Phytobacter ursingii* | Pu-PT4f | | BGNIIN_04386 | BAC0138\|dsbC\|sp\|P0AEG6\|DSBC_ECOLI | 81.435 | 237 | 43 | 1 | 1 | 237 | 1 | 236 | 4,50E-134 | 413 | 100 | BAC0138\|dsbC\|sp\|P0AEG6\|DSBC_ECOLI |
| 1433_chromosome | emmdR | *Phytobacter ursingii* | Pu-PT4f | | BGNIIN_03588 | BAC0146\|emmdR\|tr\|D5CJ69\|D5CJ69_ENTC | 89.542 | 459 | 48 | 0 | 1 | 459 | 1 | 459 | 0 | 825 | 99 | BAC0146\|emmdR\|tr\|D5CJ69\|D5CJ69_ENTCC |
| 1433_chromosome | emrA | *Phytobacter ursingii* | Pu-PT4f | | BGNIIN_03165 | BAC0147\|emrA\|sp\|P27303\|EMRA_ECOLI | 83.077 | 390 | 66 | 0 | 1 | 390 | 1 | 390 | 0 | 660 | 100 | BAC0147\|emrA\|sp\|P27303\|EMRA_ECOLI |
| 1433_chromosome | emrB | *Phytobacter ursingii* | Pu-PT4f | | BGNIIN_03166 | BAC0148\|emrB\|sp\|P0AEJ0\|EMRB_ECOLI | 93.426 | 502 | 33 | 0 | 1 | 502 | 1 | 502 | 0 | 937 | 98 | BAC0148\|emrB\|sp\|P0AEJ0\|EMRB_ECOLI |
| 1433_chromosome | emrD | *Phytobacter ursingii* | Pu-PT4f | | BGNIIN_00633 | BAC0149\|emrD\|sp\|P31442\|EMRD_ECOLI | 82.234 | 394 | 69 | 1 | 1 | 394 | 1 | 393 | 0 | 569 | 95 | BAC0149\|emrD\|sp\|P31442\|EMRD_ECOLI |
| 1433_chromosome | emrR | *Phytobacter ursingii* | Pu-PT4f | | BGNIIN_03164 | BAC0559\|emrR\|sp\|P0ACR9\|MPRA_ECOLI | 90.857 | 175 | 16 | 0 | 1 | 175 | 1 | 175 | 4.55e-121 | 334 | 99 | BAC0559\|emrR\|sp\|P0ACR9\|MPRA_ECOLI |
| 1433_chromosome | fabI | *Phytobacter ursingii* | Pu-PT4f | | BGNIIN_04531 | BAC0156\|fabI\|sp\|P0AEK4\|FABI_ECOLI | 93.893 | 262 | 16 | 0 | 1 | 262 | 1 | 262 | 0 | 510 | 100 | BAC0156\|fabI\|sp\|P0AEK4\|FABI_ECOLI |
| 1433_chromosome | fieF/yiip | *Phytobacter ursingii* | Pu-PT4f | | BGNIIN_01854 | BAC0167\|fieF/yiip\|sp\|P69380\|FIEF_ECOLI | 87.671 | 292 | 36 | 0 | 1 | 292 | 1 | 292 | 0 | 516 | 99 | BAC0167\|fieF/yiip\|sp\|P69380\|FIEF_ECOLI |
| 1433_chromosome | glpF | *Phytobacter ursingii* | Pu-PT4f | | BGNIIN_01867 | BAC0181\|glpF\|sp\|P0AER0\|GLPF_ECOLI | 89.362 | 282 | 29 | 1 | 1 | 282 | 1 | 281 | 0 | 515 | 100 | BAC0181\|glpF\|sp\|P0AER0\|GLPF_ECOLI |
| 1433_chromosome | ibpA | *Phytobacter ursingii* | Pu-PT4f | | BGNIIN_03066 | BAC0194\|ibpA\|sp\|P0C054\|IBPA_ECOLI | 94.161 | 137 | 8 | 0 | 1 | 137 | 1 | 137 | 1.9e-95 | 266 | 100 | BAC0194\|ibpA\|sp\|P0C054\|IBPA_ECOLI |
| 1433_chromosome | ibpB | *Phytobacter ursingii* | Pu-PT4f | | BGNIIN_03067 | BAC0195\|ibpB\|sp\|P0C058\|IBPB_ECOLI | 80.986 | 142 | 27 | 0 | 1 | 142 | 1 | 142 | 5,01E-70 | 243 | 100 | BAC0195\|ibpB\|sp\|P0C058\|IBPB_ECOLI |
| 1433_chromosome | iclR | *Phytobacter ursingii* | Pu-PT4f | | BGNIIN_04907 | BAC0196\|iclR\|sp\|P16528\|ICLR_ECOLI | 87.226 | 274 | 35 | 0 | 1 | 274 | 1 | 274 | 0 | 495 | 99 | BAC0196\|iclR\|sp\|P16528\|ICLR_ECOLI |
| 1433_chromosome | kexD | *Phytobacter ursingii* | Pu-PT4f | | BGNIIN_02473 | BAC0492\|kexD\|tr\|A6TA71\|A6TA71_KLEP7 | 86.403 | 1037 | 141 | 0 | 1 | 1037 | 1 | 1037 | 0 | 1841 | 99 | BAC0492\|kexD\|tr\|A6TA71\|A6TA71_KLEP7 |
| 1433_chromosome | kpnE | *Phytobacter ursingii* | Pu-PT4f | | BGNIIN_00019 | BAC0476\|kpnE\|tr\|C4X7Z3\|C4X7Z3_KLEPN | 80 | 120 | 24 | 0 | 1 | 120 | 1 | 120 | 4.06e-64 | 186 | 100 | BAC0476\|kpnE\|tr\|C4X7Z3\|C4X7Z3_KLEPN |
| 1433_chromosome | kpnF | *Phytobacter ursingii* | Pu-PT4f | | BGNIIN_00018 | BAC0477\|kpnF\|tr\|C4X7Z4\|C4X7Z4_KLEPN | 82.569 | 109 | 19 | 0 | 1 | 109 | 1 | 109 | 3.55e-61 | 177 | 100 | BAC0477\|kpnF\|tr\|C4X7Z4\|C4X7Z4_KLEPN |
| 1433_chromosome | kpnO | *Phytobacter ursingii* | Pu-PT4f | | BGNIIN_02020 | BAC0529\|kpnO\|tr\|C4XBC3\|C4XBC3_KLEPN | 81.067 | 375 | 59 | 3 | 1 | 373 | 1 | 365 | 0 | 602 | 100 | BAC0529\|kpnO\|tr\|C4XBC3\|C4XBC3_KLEPN |
| 1433_chromosome | marA | *Phytobacter ursingii* | Pu-PT4f | | BGNIIN_03731 | BAC0560\|marA\|sp\|P0ACH5\|MARA_ECOLI | 92.126 | 127 | 10 | 0 | 1 | 127 | 1 | 127 | 2,63E-71 | 245 | 100 | BAC0560\|marA\|sp\|P0ACH5\|MARA_ECOLI |
| 1433_chromosome | marR | *Phytobacter ursingii* | Pu-PT4f | | BGNIIN_03732 | BAC0561\|marR\|sp\|P27245\|MARR_ECOLI | 87.5 | 144 | 18 | 0 | 11 | 154 | 1 | 144 | 5,68E-79 | 266 | 94 | BAC0561\|marR\|sp\|P27245\|MARR_ECOLI |
| 1433_chromosome | mdfA/cmr | *Phytobacter ursingii* | Pu-PT4f | | BGNIIN_02192 | BAC0208\|mdfA/cmr\|sp\|P0AEY8\|MDFA_ECO | 86.308 | 409 | 56 | 0 | 1 | 409 | 1 | 409 | 0 | 713 | 99 | BAC0208\|mdfA/cmr\|sp\|P0AEY8\|MDFA_ECOL |
| 1433_chromosome | mdtB/yegN | *Phytobacter ursingii* | Pu-PT4f | | BGNIIN_01176 | BAC0211\|mdtB/yegN\|sp\|P76398\|MDTB_ECO | 89.904 | 1040 | 105 | 0 | 1 | 1040 | 1 | 1040 | 0 | 1832 | 100 | BAC0211\|mdtB/yegN\|sp\|P76398\|MDTB_ECOL |
| 1433_chromosome | mdtC/yegO | *Phytobacter ursingii* | Pu-PT4f | | BGNIIN_01175 | BAC0212\|mdtC/yegO\|sp\|P76399\|MDTC_EC | 89.951 | 1025 | 103 | 0 | 1 | 1025 | 1 | 1025 | 0 | 1828 | 100 | BAC0212\|mdtC/yegO\|sp\|P76399\|MDTC_ECO |
| 1433_chromosome | mdtG/yceE | *Phytobacter ursingii* | Pu-PT4f | | BGNIIN_03341 | BAC0215\|mdtG/yceE\|sp\|P25744\|MDTG_EC | 84.328 | 402 | 60 | 1 | 2 | 403 | 5 | 403 | 0 | 660 | 98 | BAC0215\|mdtG/yceE\|sp\|P25744\|MDTG_ECO |
| 1433_chromosome | mdtK/ydhE | *Phytobacter ursingii* | Pu-PT4f | | BGNIIN_04445 | BAC0218\|mdtK/ydhE\|sp\|P37340\|MDTK_ECO | 88.84 | 457 | 51 | 0 | 1 | 457 | 1 | 457 | 0 | 810 | 100 | BAC0218\|mdtK/ydhE\|sp\|P37340\|MDTK_ECO |
| 1433_chromosome | mgtA | *Phytobacter ursingii* | Pu-PT4f | | BGNIIN_01770 | BAC0087\|mgtA\|sp\|P0ABB8\|ATMA_ECOLI | 85.683 | 901 | 126 | 1 | 1 | 901 | 1 | 898 | 0 | 1607 | 100 | BAC0087\|mgtA\|sp\|P0ABB8\|ATMA_ECOLI |
| 1433_chromosome | mntH/yfeP | *Phytobacter ursingii* | Pu-PT4f | | BGNIIN_03677 | BAC0251\|mntH/yfeP\|sp\|P0A769\|MNTH_ECO | 89.563 | 412 | 43 | 0 | 1 | 412 | 1 | 412 | 0 | 728 | 100 | BAC0251\|mntH/yfeP\|sp\|P0A769\|MNTH_ECOL |
| 1433_chromosome | mntP/yebN | *Phytobacter ursingii* | Pu-PT4f | | BGNIIN_04603 | BAC0252\|mntP/yebN\|sp\|P76264\|MNTP_EC | 84.409 | 186 | 29 | 0 | 1 | 186 | 1 | 186 | 3,61E-100 | 323 | 99 | BAC0252\|mntP/yebN\|sp\|P76264\|MNTP_ECO |

| | | | | | | | | | | | | | | | | | | |
|---|---|---|---|---|---|---|---|---|---|---|---|---|---|---|---|---|---|---|
| 1433_chromosome | mntR | *Phytobacter ursingii* | Pu-PT4f | | BGNIIN_01306 | BAC0253\|mntR\|sp\|P0A9F1\|MNTR_ECOLI | 88.235 | 153 | 17 | 1 | 1 | 152 | 1 | 153 | 2.04e-93 | 263 | 97 | BAC0253\|mntR\|sp\|P0A9F1\|MNTR_ECOLI |
| 1433_chromosome | modA | *Phytobacter ursingii* | Pu-PT4f | | BGNIIN_02684 | BAC0609\|modA\|sp\|P37329\|MODA_ECOLI | 84.314 | 255 | 40 | 0 | 1 | 255 | 1 | 255 | 2,11E-145 | 443 | 99 | BAC0609\|modA\|sp\|P37329\|MODA_ECOLI |
| 1433_chromosome | modB | *Phytobacter ursingii* | Pu-PT4f | | BGNIIN_02685 | BAC0610\|modB\|sp\|P0AF01\|MODB_ECOLI | 92.576 | 229 | 17 | 0 | 1 | 229 | 1 | 229 | 1,09E-125 | 391 | 100 | BAC0610\|modB\|sp\|P0AF01\|MODB_ECOLI |
| 1433_chromosome | modC | *Phytobacter ursingii* | Pu-PT4f | | BGNIIN_02686 | BAC0611\|modC\|sp\|P09833\|MODC_ECOLI | 86.648 | 352 | 47 | 0 | 1 | 352 | 1 | 352 | 0 | 590 | 100 | BAC0611\|modC\|sp\|P09833\|MODC_ECOLI |
| 1433_chromosome | ncrA | *Phytobacter ursingii* | Pu-PT4f | | BGNIIN_00044 | BAC0698\|ncrA\|tr\|Q1KLR2\|Q1KLR2_SERMA | 82.407 | 432 | 76 | 0 | 1 | 432 | 1 | 432 | 0 | 718 | 100 | BAC0698\|ncrA\|tr\|Q1KLR2\|Q1KLR2_SERMA |
| 1433_chromosome | ncrC | *Phytobacter ursingii* | Pu-PT4f | | BGNIIN_00042 | BAC0265\|ncrC\|tr\|D5CKG5\|D5CKG5_ENTCC | 86.649 | 382 | 43 | 2 | 1 | 382 | 1 | 374 | 0 | 683 | 99 | BAC0265\|ncrC\|tr\|D5CKG5\|D5CKG5_ENTCC |
| 1433_chromosome | nfsA | *Phytobacter ursingii* | Pu-PT4f | | BGNIIN_02179 | BAC0540\|nfsA\|sp\|P17117\|NFSA_ECOLI | 82.083 | 240 | 43 | 0 | 1 | 240 | 1 | 240 | 1,55E-129 | 402 | 100 | BAC0540\|nfsA\|sp\|P17117\|NFSA_ECOLI |
| 1433_chromosome | nikA | *Phytobacter ursingii* | Pu-PT4f | | BGNIIN_02778 | BAC0270\|nikA\|sp\|P33590\|NIKA_ECOLI | 81.071 | 523 | 99 | 0 | 1 | 523 | 2 | 524 | 0 | 896 | 100 | BAC0270\|nikA\|sp\|P33590\|NIKA_ECOLI |
| 1433_chromosome | nikB | *Phytobacter ursingii* | Pu-PT4f | | BGNIIN_02777 | BAC0271\|nikB\|sp\|P33591\|NIKB_ECOLI | 83.758 | 314 | 51 | 0 | 1 | 314 | 1 | 314 | 0 | 548 | 100 | BAC0271\|nikB\|sp\|P33591\|NIKB_ECOLI |
| 1433_chromosome | nikC | *Phytobacter ursingii* | Pu-PT4f | | BGNIIN_02776 | BAC0272\|nikC\|sp\|P0AFA9\|NIKC_ECOLI | 84.477 | 277 | 43 | 0 | 1 | 277 | 1 | 277 | 2,11E-146 | 447 | 100 | BAC0272\|nikC\|sp\|P0AFA9\|NIKC_ECOLI |
| 1433_chromosome | nikR | *Phytobacter ursingii* | Pu-PT4f | | BGNIIN_02773 | BAC0275\|nikR\|sp\|P0A6Z6\|NIKR_ECOLI | 85.606 | 132 | 19 | 0 | 1 | 132 | 1 | 132 | 6.87e-72 | 207 | 89 | BAC0275\|nikR\|sp\|P0A6Z6\|NIKR_ECOLI |
| 1433_chromosome | nirB | *Phytobacter ursingii* | Pu-PT4f | | BGNIIN_00043 | BAC0277\|nirB\|tr\|Q6RUG2\|Q6RUG2_KLEOX | 85.393 | 89 | 13 | 0 | 1 | 89 | 1 | 89 | 6,43E-39 | 158 | 100 | BAC0277\|nirB\|tr\|Q6RUG2\|Q6RUG2_KLEOX |
| 1433_chromosome | ostA/lptD | *Phytobacter ursingii* | Pu-PT4f | | BGNIIN_02873 | BAC0296\|ostA/lptD\|sp\|P31554\|LPTD_ECOLI | 82.015 | 784 | 137 | 3 | 9 | 788 | 1 | 784 | 0 | 1363 | 99 | BAC0296\|ostA/lptD\|sp\|P31554\|LPTD_ECOLI |
| 1433_chromosome | oxyRkp | *Phytobacter ursingii* | Pu-PT4f | | BGNIIN_01898 | BAC0536\|oxyRkp\|tr\|C4WZN6\|C4WZN6_KLE | 97.705 | 305 | 7 | 0 | 1 | 305 | 1 | 305 | 0 | 611 | 100 | BAC0536\|oxyRkp\|tr\|C4WZN6\|C4WZN6_KLEP |
| 1433_chromosome | phoB | *Phytobacter ursingii* | Pu-PT4f | | BGNIIN_01558 | BAC0530\|phoB\|tr\|C4X6T6\|C4X6T6_KLEPN | 90.09 | 222 | 22 | 0 | 1 | 222 | 15 | 236 | 3,88E-134 | 412 | 99 | BAC0530\|phoB\|tr\|C4X6T6\|C4X6T6_KLEPN |
| 1433_chromosome | phoR | *Phytobacter ursingii* | Pu-PT4f | | BGNIIN_01557 | BAC0531\|phoR\|tr\|C4X6T5\|C4X6T5_KLEPN | 81.172 | 478 | 89 | 1 | 1 | 477 | 5 | 482 | 0 | 823 | 99 | BAC0531\|phoR\|tr\|C4X6T5\|C4X6T5_KLEPN |
| 1433_chromosome | pitA | *Phytobacter ursingii* | Pu-PT4f | | BGNIIN_00174 | BAC0312\|pitA\|sp\|P0AFJ7\|PITA_ECOLI | 85.772 | 499 | 70 | 1 | 1 | 498 | 1 | 499 | 0 | 848 | 100 | BAC0312\|pitA\|sp\|P0AFJ7\|PITA_ECOLI |
| 1433_chromosome | pstA | *Phytobacter ursingii* | Pu-PT4f | | BGNIIN_03036 | BAC0315\|pstA\|sp\|P07654\|PSTA_ECOLI | 91.186 | 295 | 26 | 0 | 1 | 295 | 1 | 295 | 0 | 541 | 100 | BAC0315\|pstA\|sp\|P07654\|PSTA_ECOLI |
| 1433_chromosome | pstB | *Phytobacter ursingii* | Pu-PT4f | | BGNIIN_03037 | BAC0316\|pstB\|sp\|P0AAH0\|PSTB_ECOLI | 97.276 | 257 | 7 | 0 | 1 | 257 | 1 | 257 | 0 | 526 | 100 | BAC0316\|pstB\|sp\|P0AAH0\|PSTB_ECOLI |
| 1433_chromosome | pstC | *Phytobacter ursingii* | Pu-PT4f | | BGNIIN_03035 | BAC0317\|pstC\|sp\|P0AGH8\|PSTC_ECOLI | 94.671 | 319 | 17 | 0 | 1 | 319 | 1 | 319 | 0 | 593 | 100 | BAC0317\|pstC\|sp\|P0AGH8\|PSTC_ECOLI |
| 1433_chromosome | pstS | *Phytobacter ursingii* | Pu-PT4f | | BGNIIN_03034 | BAC0318\|pstS\|sp\|P0AG82\|PSTS_ECOLI | 87.861 | 346 | 42 | 0 | 1 | 346 | 1 | 346 | 0 | 602 | 100 | BAC0318\|pstS\|sp\|P0AG82\|PSTS_ECOLI |
| 1433_chromosome | rcnR/yohL | *Phytobacter ursingii* | Pu-PT4f | | BGNIIN_05041 | BAC0332\|rcnR/yohL\|sp\|P64530\|RCNR_ECO | 87.778 | 90 | 11 | 0 | 1 | 90 | 1 | 90 | 2,35E-39 | 161 | 100 | BAC0332\|rcnR/yohL\|sp\|P64530\|RCNR_ECOL |
| 1433_chromosome | robA | *Phytobacter ursingii* | Pu-PT4f | | BGNIIN_02810 | BAC0334\|robA\|sp\|P0ACI0\|ROB_ECOLI | 82.007 | 289 | 52 | 0 | 1 | 289 | 1 | 289 | 0 | 498 | 100 | BAC0334\|robA\|sp\|P0ACI0\|ROB_ECOLI |
| 1433_chromosome | rpoS | *Phytobacter ursingii* | Pu-PT4f | | BGNIIN_04789 | BAC0335\|rpoS\|sp\|P35540\|RPOS_SHIFL | 98.788 | 330 | 4 | 0 | 1 | 330 | 1 | 330 | 0 | 652 | 100 | BAC0335\|rpoS\|sp\|P35540\|RPOS_SHIFL |
| 1433_chromosome | smdA | *Phytobacter ursingii* | Pu-PT4f | | BGNIIN_02533 | BAC0353\|smdA\|tr\|A7VN01\|A7VN01_SERMA | 81.431 | 587 | 109 | 0 | 1 | 587 | 1 | 587 | 0 | 954 | 100 | BAC0353\|smdA\|tr\|A7VN01\|A7VN01_SERMA |
| 1433_chromosome | sodA | *Phytobacter ursingii* | Pu-PT4f | | BGNIIN_01847 | BAC0368\|sodA\|sp\|P00448\|SODM_ECOLI | 97.087 | 206 | 6 | 0 | 1 | 206 | 1 | 206 | 1,32E-136 | 417 | 100 | BAC0368\|sodA\|sp\|P00448\|SODM_ECOLI |
| 1433_chromosome | sodB | *Phytobacter ursingii* | Pu-PT4f | | BGNIIN_00986 | BAC0707\|sodB\|sp\|P0AGD3\|SODF_ECOLI | 90.674 | 193 | 18 | 0 | 1 | 193 | 1 | 193 | 4.61e-133 | 366 | 100 | BAC0707\|sodB\|sp\|P0AGD3\|SODF_ECOLI |
| 1433_chromosome | soxR | *Phytobacter ursingii* | Pu-PT4f | | BGNIIN_04949 | BAC0370\|soxR\|sp\|P0ACS2\|SOXR_ECOLI | 90.132 | 152 | 15 | 0 | 1 | 152 | 1 | 152 | 3.24e-102 | 285 | 100 | BAC0370\|soxR\|sp\|P0ACS2\|SOXR_ECOLI |
| 1433_chromosome | soxS | *Phytobacter ursingii* | Pu-PT4f | | BGNIIN_04948 | BAC0371\|soxS\|sp\|P0A9E2\|SOXS_ECOLI | 90.476 | 105 | 10 | 0 | 1 | 105 | 1 | 105 | 4.9e-69 | 197 | 98 | BAC0371\|soxS\|sp\|P0A9E2\|SOXS_ECOLI |
| 1433_chromosome | sugE | *Phytobacter ursingii* | Pu-PT4f | | BGNIIN_03999 | BAC0378\|sugE\|sp\|P69937\|SUGE_ECOLI | 87.5 | 104 | 13 | 0 | 1 | 104 | 1 | 104 | 2.53e-59 | 172 | 99 | BAC0378\|sugE\|sp\|P69937\|SUGE_ECOLI |
| 1433_chromosome | tolC | *Phytobacter ursingii* | Pu-PT4f | | BGNIIN_04289 | BAC0393\|tolC\|sp\|P02930\|TOLC_ECOLI | 86.777 | 484 | 60 | 2 | 1 | 480 | 1 | 484 | 0 | 823 | 99 | BAC0393\|tolC\|sp\|P02930\|TOLC_ECOLI |
| 1433_chromosome | ychH | *Phytobacter ursingii* | Pu-PT4f | | BGNIIN_04469 | BAC0434\|ychH\|sp\|P0AB49\|YCHH_ECOLI | 86.957 | 92 | 11 | 1 | 1 | 91 | 1 | 92 | 1,89E-30 | 139 | 100 | BAC0434\|ychH\|sp\|P0AB49\|YCHH_ECOLI |
| 1433_chromosome | yieF | *Phytobacter ursingii* | Pu-PT4f | | BGNIIN_03043 | BAC0541\|yieF\|sp\|P0AGE6\|YIEF_ECOLI | 83.422 | 187 | 31 | 0 | 1 | 187 | 1 | 187 | 8,88E-103 | 327 | 99 | BAC0541\|yieF\|sp\|P0AGE6\|YIEF_ECOLI |
| 1433_chromosome | zntR/yhdM | *Phytobacter ursingii* | Pu-PT4f | | BGNIIN_02942 | BAC0462\|zntR/yhdM\|sp\|P0ACS5\|ZNTR_ECO | 86.429 | 140 | 19 | 0 | 1 | 140 | 1 | 140 | 8.27e-91 | 255 | 99 | BAC0462\|zntR/yhdM\|sp\|P0ACS5\|ZNTR_ECO |
| 1433_chromosome | znuB/yebI | *Phytobacter ursingii* | Pu-PT4f | | BGNIIN_04207 | BAC0464\|znuB/yebI\|sp\|P39832\|ZNUB_ECOL | 92.337 | 261 | 20 | 0 | 1 | 261 | 1 | 261 | 7,69E-158 | 475 | 100 | BAC0464\|znuB/yebI\|sp\|P39832\|ZNUB_ECOLI |
| 1433_chromosome | znuC/yebM | *Phytobacter ursingii* | Pu-PT4f | | BGNIIN_04206 | BAC0465\|znuC/yebM\|sp\|P0A9X1\|ZNUC_EC | 88 | 250 | 30 | 0 | 1 | 250 | 1 | 250 | 6,78E-149 | 449 | 99 | BAC0465\|znuC/yebM\|sp\|P0A9X1\|ZNUC_ECO |
| 1433_chromosome | zraR/hydH | *Phytobacter ursingii* | Pu-PT4f | | BGNIIN_03642 | BAC0467\|zraR/hydH\|sp\|P14375\|ZRAR_ECO | 82.432 | 444 | 74 | 2 | 1 | 443 | 1 | 441 | 0 | 736 | 100 | BAC0467\|zraR/hydH\|sp\|P14375\|ZRAR_ECOL |
| 1433_chromosome | zupT/ygiE | *Phytobacter ursingii* | Pu-PT4f | | BGNIIN_04285 | BAC0469\|zupT/ygiE\|sp\|P0A8H3\|ZUPT_ECO | 88.803 | 259 | 27 | 1 | 1 | 259 | 1 | 257 | 1,59E-140 | 431 | 100 | BAC0469\|zupT/ygiE\|sp\|P0A8H3\|ZUPT_ECOL |
| 1433_chromosome | zur/yjbK | *Phytobacter ursingii* | Pu-PT4f | | BGNIIN_04931 | BAC0470\|zur/yjbK\|sp\|P0AC51\|ZUR_ECOLI | 88.304 | 171 | 20 | 0 | 1 | 171 | 1 | 171 | 1.9e-114 | 317 | 100 | BAC0470\|zur/yjbK\|sp\|P0AC51\|ZUR_ECOLI |
| 14986_plasmid_0 | merA | *Phytobacter diazotrophicus* | Pd-PT1 | 1 | HKLOOH_0071 | sp\|P94702\|MERA_ENTAG | 99.465 | 561 | 3 | 0 | 1 | 561 | 1 | 561 | 0 | 1131 | 100 | sp\|P94702\|MERA_ENTAG |
| 14986_plasmid_0 | merC | *Phytobacter diazotrophicus* | Pd-PT1 | 1 | HKLOOH_0072 | BAC0664\|merC\|tr\|O66048\|O66048_PSEST | 80.142 | 141 | 28 | 0 | 1 | 141 | 1 | 141 | 2,01E-63 | 226 | 100 | BAC0664\|merC\|tr\|O66048\|O66048_PSEST |
| 14986_plasmid_0 | merD | *Phytobacter diazotrophicus* | Pd-PT1 | 1 | HKLOOH_0070 | sp\|P0A2Q7\|MERD_ENTAG | 100 | 121 | 0 | 0 | 1 | 121 | 1 | 121 | 1.72e-83 | 235 | 100 | sp\|P0A2Q7\|MERD_ENTAG |
| 14986_plasmid_0 | merE | *Phytobacter diazotrophicus* | Pd-PT1 | 1 | HKLOOH_0069 | BAC0672\|merE\|tr\|Q79BE4\|Q79BE4_PSEST | 96.154 | 78 | 3 | 0 | 1 | 78 | 1 | 78 | 2,00E-51 | 150 | 100 | BAC0672\|merE\|tr\|Q79BE4\|Q79BE4_PSEST |
| 14986_plasmid_0 | merP | *Phytobacter diazotrophicus* | Pd-PT1 | 1 | HKLOOH_0073 | sp\|P0A218\|MERP_ENTCL | 100 | 91 | 0 | 0 | 1 | 91 | 1 | 91 | 9,90E-49 | 182 | 100 | sp\|P0A218\|MERP_ENTCL |
| 14986_plasmid_0 | merR | *Phytobacter diazotrophicus* | Pd-PT1 | 1 | HKLOOH_0075 | BAC0689\|merR\|tr\|Q934S8\|Q934S8_THIFE | 88.742 | 151 | 17 | 0 | 1 | 151 | 1 | 151 | 1.76e-98 | 275 | 100 | BAC0689\|merR\|tr\|Q934S8\|Q934S8_THIFE |
| 14986_plasmid_0 | merT | *Phytobacter diazotrophicus* | Pd-PT1 | 1 | HKLOOH_0074 | sp\|P94700\|MERT_ENTAG | 100 | 120 | 0 | 0 | 2 | 121 | 7 | 126 | 2.75e-84 | 237 | 99 | sp\|P94700\|MERT_ENTAG |
| 14986_chromosome | acrA | *Phytobacter diazotrophicus* | Pd-PT1 | | KLPGEK_01560 | BAC0005\|acrA\|sp\|P0AE06\|ACRA_ECOLI | 84.171 | 398 | 62 | 1 | 1 | 398 | 1 | 397 | 0 | 642 | 100 | BAC0005\|acrA\|sp\|P0AE06\|ACRA_ECOLI |
| 14986_chromosome | acrB | *Phytobacter diazotrophicus* | Pd-PT1 | | KLPGEK_01559 | BAC0006\|acrB\|sp\|P31224\|ACRB_ECOLI | 89.228 | 1049 | 113 | 0 | 1 | 1049 | 1 | 1049 | 0 | 1907 | 100 | BAC0006\|acrB\|sp\|P31224\|ACRB_ECOLI |
| 14986_chromosome | acrD | *Phytobacter diazotrophicus* | Pd-PT1 | | KLPGEK_03582 | BAC0563\|acrD\|tr\|Q8ZN77\|Q8ZN77_SALTY | 90.725 | 1035 | 96 | 0 | 1 | 1035 | 1 | 1035 | 0 | 1945 | 99 | BAC0563\|acrD\|tr\|Q8ZN77\|Q8ZN77_SALTY |
| 14986_chromosome | actP/yjcG | *Phytobacter diazotrophicus* | Pd-PT1 | | KLPGEK_03317 | BAC0564\|actP/yjcG\|sp\|P32705\|ACTP_ECOL | 90.71 | 549 | 51 | 0 | 1 | 549 | 1 | 549 | 0 | 1009 | 100 | BAC0564\|actP/yjcG\|sp\|P32705\|ACTP_ECOLI |
| 14986_chromosome | arsB | *Phytobacter diazotrophicus* | Pd-PT1 | | KLPGEK_03265 | BAC0577\|arsB\|sp\|P74985\|ARSB_YEREN | 90.443 | 429 | 41 | 0 | 1 | 429 | 1 | 429 | 0 | 769 | 100 | BAC0577\|arsB\|sp\|P74985\|ARSB_YEREN |
| 14986_chromosome | arsC | *Phytobacter diazotrophicus* | Pd-PT1 | | KLPGEK_03266 | BAC0584\|arsC\|sp\|O50595\|ARSC_ACIMA | 83.688 | 141 | 23 | 0 | 1 | 141 | 1 | 141 | 3,01E-75 | 256 | 100 | BAC0584\|arsC\|sp\|O50595\|ARSC_ACIMA |
| 14986_chromosome | arsC | *Phytobacter diazotrophicus* | Pd-PT1 | | KLPGEK_04776 | BAC0584\|arsC\|sp\|O50595\|ARSC_ACIMA | 92.199 | 141 | 11 | 0 | 1 | 141 | 1 | 141 | 3,26E-80 | 269 | 100 | BAC0584\|arsC\|sp\|O50595\|ARSC_ACIMA |
| 14986_chromosome | arsH | *Phytobacter diazotrophicus* | Pd-PT1 | | KLPGEK_03263 | BAC0034\|arsH\|tr\|E8PS81\|E8PS81_YERPE | 92.241 | 232 | 18 | 0 | 1 | 232 | 1 | 232 | 7,10E-150 | 450 | 100 | BAC0034\|arsH\|tr\|E8PS81\|E8PS81_YERPE |
| 14986_chromosome | arsR | *Phytobacter diazotrophicus* | Pd-PT1 | | KLPGEK_03264 | BAC0588\|arsR\|tr\|P74986\|P74986_YEREN | 82.178 | 101 | 17 | 1 | 1 | 100 | 1 | 101 | 9.43e-59 | 172 | 94 | BAC0588\|arsR\|tr\|P74986\|P74986_YEREN |
| 14986_chromosome | baeR | *Phytobacter diazotrophicus* | Pd-PT1 | | KLPGEK_04970 | BAC0039\|baeR\|sp\|P69228\|BAER_ECOLI | 93.75 | 240 | 15 | 0 | 1 | 240 | 1 | 240 | 7,63E-154 | 461 | 100 | BAC0039\|baeR\|sp\|P69228\|BAER_ECOLI |
| 14986_chromosome | bcr | *Phytobacter diazotrophicus* | Pd-PT1 | | KLPGEK_04367 | BAC0041\|bcr\|sp\|P28246\|BCR_ECOLI | 85.859 | 396 | 56 | 0 | 1 | 396 | 1 | 396 | 0 | 662 | 99 | BAC0041\|bcr\|sp\|P28246\|BCR_ECOLI |
| 14986_chromosome | bhsA/ycfR/com | *Phytobacter diazotrophicus* | Pd-PT1 | | KLPGEK_02130 | BAC0049\|bhsA/ycfR/comC\|sp\|P0AB40\|BHSA | 81.176 | 85 | 16 | 0 | 1 | 85 | 1 | 85 | 2,21E-31 | 141 | 100 | BAC0049\|bhsA/ycfR/comC\|sp\|P0AB40\|BHSA_ |
| 14986_chromosome | copA | *Phytobacter diazotrophicus* | Pd-PT1 | | KLPGEK_04104 | BAC0725\|copA\|sp\|Q59385\|COPA_ECOLI | 85.252 | 834 | 122 | 1 | 1 | 833 | 1 | 834 | 0 | 1394 | 100 | BAC0725\|copA\|sp\|Q59385\|COPA_ECOLI |
| 14986_chromosome | corA | *Phytobacter diazotrophicus* | Pd-PT1 | | KLPGEK_04290 | BAC0641\|corA\|sp\|P0A2R8\|CORA_SALTY | 95.253 | 316 | 15 | 0 | 1 | 316 | 1 | 316 | 0 | 616 | 100 | BAC0641\|corA\|sp\|P0A2R8\|CORA_SALTY |
| 14986_chromosome | corC | *Phytobacter diazotrophicus* | Pd-PT1 | | KLPGEK_01862 | BAC0088\|corC\|sp\|P0A2L3\|CORC_SALTY | 93.836 | 292 | 17 | 1 | 1 | 291 | 1 | 292 | 0 | 529 | 100 | BAC0088\|corC\|sp\|P0A2L3\|CORC_SALTY |
| 14986_chromosome | corD | *Phytobacter diazotrophicus* | Pd-PT1 | | KLPGEK_05223 | BAC0644\|corD\|sp\|Q56017\|APAG_SALTY | 84.8 | 125 | 19 | 0 | 1 | 125 | 1 | 125 | 2.34e-77 | 220 | 100 | BAC0644\|corD\|sp\|Q56017\|APAG_SALTY |
| 14986_chromosome | cpxA | *Phytobacter diazotrophicus* | Pd-PT1 | | KLPGEK_02971 | BAC0532\|cpxA\|tr\|C4WZK5\|C4WZK5_KLEPN | 94.53 | 457 | 25 | 0 | 1 | 457 | 1 | 457 | 0 | 822 | 100 | BAC0532\|cpxA\|tr\|C4WZK5\|C4WZK5_KLEPN |
| 14986_chromosome | cpxR | *Phytobacter diazotrophicus* | Pd-PT1 | | KLPGEK_02972 | BAC0533\|cpxR\|tr\|C4WZK6\|C4WZK6_KLEPN | 96.121 | 232 | 9 | 0 | 1 | 232 | 1 | 232 | 4.62e-155 | 425 | 100 | BAC0533\|cpxR\|tr\|C4WZK6\|C4WZK6_KLEPN |
| 14986_chromosome | cueR/ybbI | *Phytobacter diazotrophicus* | Pd-PT1 | | KLPGEK_04062 | BAC0105\|cueR/ybbI\|sp\|P0A9G4\|CUER_ECO | 84.328 | 134 | 21 | 0 | 1 | 134 | 1 | 134 | 2.71e-86 | 243 | 97 | BAC0105\|cueR/ybbI\|sp\|P0A9G4\|CUER_ECOL |
| 14986_chromosome | cutA | *Phytobacter diazotrophicus* | Pd-PT1 | | KLPGEK_00256 | BAC0113\|cutA\|sp\|P69488\|CUTA_ECOLI | 80.392 | 102 | 20 | 0 | 6 | 107 | 11 | 112 | 8.94e-61 | 177 | 95 | BAC0113\|cutA\|sp\|P69488\|CUTA_ECOLI |
| 14986_chromosome | cutE/lnt | *Phytobacter diazotrophicus* | Pd-PT1 | | KLPGEK_01861 | BAC0115\|cutE/lnt\|sp\|P23930\|LNT_ECOLI | 83.398 | 512 | 85 | 0 | 1 | 512 | 1 | 512 | 0 | 882 | 100 | BAC0115\|cutE/lnt\|sp\|P23930\|LNT_ECOLI |
| 14986_chromosome | dsbA | *Phytobacter diazotrophicus* | Pd-PT1 | | KLPGEK_02911 | BAC0136\|dsbA\|sp\|P0AEG4\|DSBA_ECOLI | 80.769 | 208 | 39 | 1 | 1 | 207 | 1 | 208 | 3,51E-114 | 360 | 100 | BAC0136\|dsbA\|sp\|P0AEG4\|DSBA_ECOLI |
| 14986_chromosome | dsbB | *Phytobacter diazotrophicus* | Pd-PT1 | | KLPGEK_00440 | BAC0137\|dsbB\|sp\|P0A6M2\|DSBB_ECOLI | 82.955 | 176 | 30 | 0 | 1 | 176 | 1 | 176 | 1.18e-112 | 313 | 100 | BAC0137\|dsbB\|sp\|P0A6M2\|DSBB_ECOLI |
| 14986_chromosome | dsbC | *Phytobacter diazotrophicus* | Pd-PT1 | | KLPGEK_04598 | BAC0138\|dsbC\|sp\|P0AEG6\|DSBC_ECOLI | 82.278 | 237 | 41 | 1 | 1 | 237 | 1 | 236 | 5,42E-135 | 412 | 100 | BAC0138\|dsbC\|sp\|P0AEG6\|DSBC_ECOLI |
| 14986_chromosome | emmdR | *Phytobacter diazotrophicus* | Pd-PT1 | | KLPGEK_00228 | BAC0146\|emmdR\|tr\|D5CJ69\|D5CJ69_ENTC | 89.542 | 459 | 48 | 0 | 1 | 459 | 1 | 459 | 0 | 825 | 99 | BAC0146\|emmdR\|tr\|D5CJ69\|D5CJ69_ENTCC |
| 14986_chromosome | emrA | *Phytobacter diazotrophicus* | Pd-PT1 | | KLPGEK_03122 | BAC0147\|emrA\|sp\|P27303\|EMRA_ECOLI | 83.077 | 390 | 66 | 0 | 1 | 390 | 1 | 390 | 0 | 659 | 100 | BAC0147\|emrA\|sp\|P27303\|EMRA_ECOLI |
| 14986_chromosome | emrB | *Phytobacter diazotrophicus* | Pd-PT1 | | KLPGEK_03123 | BAC0148\|emrB\|sp\|P0AEJ0\|EMRB_ECOLI | 94.024 | 502 | 30 | 0 | 1 | 502 | 1 | 502 | 0 | 939 | 98 | BAC0148\|emrB\|sp\|P0AEJ0\|EMRB_ECOLI |
| 14986_chromosome | emrD | *Phytobacter diazotrophicus* | Pd-PT1 | | KLPGEK_02688 | BAC0149\|emrD\|sp\|P31442\|EMRD_ECOLI | 82.308 | 390 | 69 | 0 | 1 | 390 | 1 | 390 | 0 | 566 | 94 | BAC0149\|emrD\|sp\|P31442\|EMRD_ECOLI |
| 14986_chromosome | emrR | *Phytobacter diazotrophicus* | Pd-PT1 | | KLPGEK_03121 | BAC0559\|emrR\|sp\|P0ACR9\|MPRA_ECOLI | 91.429 | 175 | 15 | 0 | 1 | 175 | 1 | 175 | 1,52E-105 | 335 | 99 | BAC0559\|emrR\|sp\|P0ACR9\|MPRA_ECOLI |
| 14986_chromosome | fabI | *Phytobacter diazotrophicus* | Pd-PT1 | | KLPGEK_03076 | BAC0156\|fabI\|sp\|P0AEK4\|FABI_ECOLI | 93.893 | 262 | 16 | 0 | 1 | 262 | 1 | 262 | 0 | 510 | 100 | BAC0156\|fabI\|sp\|P0AEK4\|FABI_ECOLI |
| 14986_chromosome | fieF/yiip | *Phytobacter diazotrophicus* | Pd-PT1 | | KLPGEK_02974 | BAC0167\|fieF/yiip\|sp\|P69380\|FIEF_ECOLI | 88.356 | 292 | 34 | 0 | 1 | 292 | 1 | 292 | 0 | 516 | 99 | BAC0167\|fieF/yiip\|sp\|P69380\|FIEF_ECOLI |
| 14986_chromosome | glpF | *Phytobacter diazotrophicus* | Pd-PT1 | | KLPGEK_02987 | BAC0181\|glpF\|sp\|P0AER0\|GLPF_ECOLI | 89.362 | 282 | 29 | 1 | 1 | 282 | 1 | 281 | 0 | 515 | 100 | BAC0181\|glpF\|sp\|P0AER0\|GLPF_ECOLI |
| 14986_chromosome | ibpA | *Phytobacter diazotrophicus* | Pd-PT1 | | KLPGEK_02678 | BAC0194\|ibpA\|sp\|P0C054\|IBPA_ECOLI | 94.161 | 137 | 8 | 0 | 1 | 137 | 1 | 137 | 9,34E-80 | 265 | 100 | BAC0194\|ibpA\|sp\|P0C054\|IBPA_ECOLI |
| 14986_chromosome | ibpB | *Phytobacter diazotrophicus* | Pd-PT1 | | KLPGEK_02679 | BAC0195\|ibpB\|sp\|P0C058\|IBPB_ECOLI | 80.986 | 142 | 27 | 0 | 1 | 142 | 1 | 142 | 2,54E-70 | 244 | 100 | BAC0195\|ibpB\|sp\|P0C058\|IBPB_ECOLI |
| 14986_chromosome | iclR | *Phytobacter diazotrophicus* | Pd-PT1 | | KLPGEK_03389 | BAC0196\|iclR\|sp\|P16528\|ICLR_ECOLI | 87.591 | 274 | 34 | 0 | 1 | 274 | 1 | 274 | 0 | 497 | 99 | BAC0196\|iclR\|sp\|P16528\|ICLR_ECOLI |
| 14986_chromosome | kexD | *Phytobacter diazotrophicus* | Pd-PT1 | | KLPGEK_02443 | BAC0492\|kexD\|tr\|A6TA71\|A6TA71_KLEP7 | 85.921 | 1037 | 146 | 0 | 1 | 1037 | 1 | 1037 | 0 | 1835 | 99 | BAC0492\|kexD\|tr\|A6TA71\|A6TA71_KLEP7 |
| 14986_chromosome | kpnE | *Phytobacter diazotrophicus* | Pd-PT1 | | KLPGEK_04796 | BAC0476\|kpnE\|tr\|C4X7Z3\|C4X7Z3_KLEPN | 81.667 | 120 | 22 | 0 | 1 | 120 | 1 | 120 | 1.63e-65 | 189 | 100 | BAC0476\|kpnE\|tr\|C4X7Z3\|C4X7Z3_KLEPN |
| 14986_chromosome | kpnF | *Phytobacter diazotrophicus* | Pd-PT1 | | KLPGEK_04797 | BAC0477\|kpnF\|tr\|C4X7Z4\|C4X7Z4_KLEPN | 83.486 | 109 | 18 | 0 | 1 | 109 | 1 | 109 | 6.4e-63 | 182 | 100 | BAC0477\|kpnF\|tr\|C4X7Z4\|C4X7Z4_KLEPN |
| 14986_chromosome | kpnO | *Phytobacter diazotrophicus* | Pd-PT1 | | KLPGEK_04386 | BAC0529\|kpnO\|tr\|C4XBC3\|C4XBC3_KLEPN | 82.4 | 375 | 54 | 3 | 1 | 373 | 1 | 365 | 0 | 606 | 100 | BAC0529\|kpnO\|tr\|C4XBC3\|C4XBC3_KLEPN |
| 14986_chromosome | marA | *Phytobacter diazotrophicus* | Pd-PT1 | | KLPGEK_01179 | BAC0560\|marA\|sp\|P0ACH5\|MARA_ECOLI | 92.126 | 127 | 10 | 0 | 1 | 127 | 1 | 127 | 2,63E-71 | 245 | 100 | BAC0560\|marA\|sp\|P0ACH5\|MARA_ECOLI |
| 14986_chromosome | marR | *Phytobacter diazotrophicus* | Pd-PT1 | | KLPGEK_01178 | BAC0561\|marR\|sp\|P27245\|MARR_ECOLI | 86.806 | 144 | 19 | 0 | 11 | 154 | 1 | 144 | 8.17e-94 | 263 | 94 | BAC0561\|marR\|sp\|P27245\|MARR_ECOLI |
| 14986_chromosome | mdfA/cmr | *Phytobacter diazotrophicus* | Pd-PT1 | | KLPGEK_01275 | BAC0208\|mdfA/cmr\|sp\|P0AEY8\|MDFA_ECO | 87.286 | 409 | 52 | 0 | 1 | 409 | 1 | 409 | 0 | 716 | 99 | BAC0208\|mdfA/cmr\|sp\|P0AEY8\|MDFA_ECOL |
| 14986_chromosome | mdtB/yegN | *Phytobacter diazotrophicus* | Pd-PT1 | | KLPGEK_04966 | BAC0211\|mdtB/yegN\|sp\|P76398\|MDTB_ECO | 90.192 | 1040 | 102 | 0 | 1 | 1040 | 1 | 1040 | 0 | 1837 | 100 | BAC0211\|mdtB/yegN\|sp\|P76398\|MDTB_ECOL |
| 14986_chromosome | mdtC/yegO | *Phytobacter diazotrophicus* | Pd-PT1 | | KLPGEK_04967 | BAC0212\|mdtC/yegO\|sp\|P76399\|MDTC_ECO | 89.561 | 1025 | 107 | 0 | 1 | 1025 | 1 | 1025 | 0 | 1819 | 100 | BAC0212\|mdtC/yegO\|sp\|P76399\|MDTC_ECO |
| 14986_chromosome | mdtG/yceE | *Phytobacter diazotrophicus* | Pd-PT1 | | KLPGEK_02067 | BAC0215\|mdtG/yceE\|sp\|P25744\|MDTG_ECO | 83.168 | 404 | 68 | 0 | 2 | 405 | 5 | 408 | 0 | 660 | 99 | BAC0215\|mdtG/yceE\|sp\|P25744\|MDTG_ECO |

| | | | | | | | | | | | | | | | | | |
|---|---|---|---|---|---|---|---|---|---|---|---|---|---|---|---|---|---|
| 14986_chromosome | mdtK/ydhE | *Phytobacter diazotrophicus* | Pd-PT1 | KLPGEK_02545 | BAC0218\|mdtK/ydhE\|sp\|P37340\|MDTK_ECO | 89.278 | 457 | 49 | 0 | 1 | 457 | 1 | 457 | 0 | 814 | 100 | BAC0218\|mdtK/ydhE\|sp\|P37340\|MDTK_ECO |
| 14986_chromosome | mgtA | *Phytobacter diazotrophicus* | Pd-PT1 | KLPGEK_02275 | BAC0087\|mgtA\|sp\|P0ABB8\|ATMA_ECOLI | 85.128 | 901 | 131 | 1 | 1 | 901 | 1 | 898 | 0 | 1600 | 100 | BAC0087\|mgtA\|sp\|P0ABB8\|ATMA_ECOLI |
| 14986_chromosome | mntH/yfeP | *Phytobacter diazotrophicus* | Pd-PT1 | KLPGEK_01728 | BAC0251\|mntH/yfeP\|sp\|P0A769\|MNTH_ECO | 90.291 | 412 | 40 | 0 | 1 | 412 | 1 | 412 | 0 | 731 | 100 | BAC0251\|mntH/yfeP\|sp\|P0A769\|MNTH_ECO |
| 14986_chromosome | mntP/yebN | *Phytobacter diazotrophicus* | Pd-PT1 | KLPGEK_03810 | BAC0252\|mntP/yebN\|sp\|P76264\|MNTP_ECO | 82.796 | 186 | 32 | 0 | 1 | 186 | 1 | 186 | 2.72e-113 | 316 | 99 | BAC0252\|mntP/yebN\|sp\|P76264\|MNTP_ECO |
| 14986_chromosome | mntR | *Phytobacter diazotrophicus* | Pd-PT1 | KLPGEK_02801 | BAC0253\|mntR\|sp\|P0A9F1\|MNTR_ECOLI | 89.542 | 153 | 15 | 1 | 1 | 152 | 1 | 153 | 6,73E-81 | 269 | 97 | BAC0253\|mntR\|sp\|P0A9F1\|MNTR_ECOLI |
| 14986_chromosome | modA | *Phytobacter diazotrophicus* | Pd-PT1 | KLPGEK_02859 | BAC0609\|modA\|sp\|P37329\|MODA_ECOLI | 83.529 | 255 | 42 | 0 | 1 | 255 | 1 | 255 | 6.3e-160 | 439 | 99 | BAC0609\|modA\|sp\|P37329\|MODA_ECOLI |
| 14986_chromosome | modB | *Phytobacter diazotrophicus* | Pd-PT1 | KLPGEK_02858 | BAC0610\|modB\|sp\|P0AF01\|MODB_ECOLI | 91.703 | 229 | 19 | 0 | 1 | 229 | 1 | 229 | 1.23e-140 | 388 | 100 | BAC0610\|modB\|sp\|P0AF01\|MODB_ECOLI |
| 14986_chromosome | modC | *Phytobacter diazotrophicus* | Pd-PT1 | KLPGEK_02857 | BAC0611\|modC\|sp\|P09833\|MODC_ECOLI | 85.795 | 352 | 50 | 0 | 1 | 352 | 1 | 352 | 0 | 583 | 100 | BAC0611\|modC\|sp\|P09833\|MODC_ECOLI |
| 14986_chromosome | modE | *Phytobacter diazotrophicus* | Pd-PT1 | KLPGEK_02862 | BAC0608\|modE\|sp\|P0A9G8\|MODE_ECOLI | 82.061 | 262 | 47 | 0 | 1 | 262 | 1 | 262 | 1.69e-141 | 393 | 100 | BAC0608\|modE\|sp\|P0A9G8\|MODE_ECOLI |
| 14986_chromosome | nfsA | *Phytobacter diazotrophicus* | Pd-PT1 | KLPGEK_01291 | BAC0540\|nfsA\|sp\|P17117\|NFSA_ECOLI | 81.667 | 240 | 44 | 0 | 1 | 240 | 1 | 240 | 3,13E-128 | 398 | 100 | BAC0540\|nfsA\|sp\|P17117\|NFSA_ECOLI |
| 14986_chromosome | nikA | *Phytobacter diazotrophicus* | Pd-PT1 | KLPGEK_01056 | BAC0270\|nikA\|sp\|P33590\|NIKA_ECOLI | 80.88 | 523 | 100 | 0 | 1 | 523 | 2 | 524 | 0 | 899 | 100 | BAC0270\|nikA\|sp\|P33590\|NIKA_ECOLI |
| 14986_chromosome | nikB | *Phytobacter diazotrophicus* | Pd-PT1 | KLPGEK_01057 | BAC0271\|nikB\|sp\|P33591\|NIKB_ECOLI | 84.076 | 314 | 50 | 0 | 1 | 314 | 1 | 314 | 0 | 548 | 100 | BAC0271\|nikB\|sp\|P33591\|NIKB_ECOLI |
| 14986_chromosome | nikC | *Phytobacter diazotrophicus* | Pd-PT1 | KLPGEK_01058 | BAC0272\|nikC\|sp\|P0AFA9\|NIKC_ECOLI | 84.477 | 277 | 43 | 0 | 1 | 277 | 1 | 277 | 5.59e-163 | 449 | 100 | BAC0272\|nikC\|sp\|P0AFA9\|NIKC_ECOLI |
| 14986_chromosome | nikR | *Phytobacter diazotrophicus* | Pd-PT1 | KLPGEK_01061 | BAC0275\|nikR\|sp\|P0A6Z6\|NIKR_ECOLI | 81.818 | 132 | 24 | 0 | 1 | 132 | 1 | 132 | 2.55e-68 | 198 | 89 | BAC0275\|nikR\|sp\|P0A6Z6\|NIKR_ECOLI |
| 14986_chromosome | oqxA | *Phytobacter diazotrophicus* | Pd-PT1 | KLPGEK_03406 | BAC0294\|oqxA\|tr\|Q69HW3\|Q69HW3_ECOL | 90.537 | 391 | 37 | 0 | 1 | 391 | 1 | 391 | 0 | 684 | 100 | BAC0294\|oqxA\|tr\|Q69HW3\|Q69HW3_ECOLX |
| 14986_chromosome | oqxB | *Phytobacter diazotrophicus* | Pd-PT1 | KLPGEK_03407 | BAC0295\|oqxB\|tr\|Q69HW2\|Q69HW2_ECOL | 96.952 | 1050 | 32 | 0 | 1 | 1050 | 1 | 1050 | 0 | 2056 | 100 | BAC0295\|oqxB\|tr\|Q69HW2\|Q69HW2_ECOLX |
| 14986_chromosome | ostA/lptD | *Phytobacter diazotrophicus* | Pd-PT1 | KLPGEK_05219 | BAC0296\|ostA/lptD\|sp\|P31554\|LPTD_ECOL | 82.398 | 784 | 134 | 3 | 9 | 788 | 1 | 784 | 0 | 1366 | 99 | BAC0296\|ostA/lptD\|sp\|P31554\|LPTD_ECOLI |
| 14986_chromosome | oxyRkp | *Phytobacter diazotrophicus* | Pd-PT1 | KLPGEK_03023 | BAC0536\|oxyRkp\|tr\|C4WZN6\|C4WZN6_KLE | 97.705 | 305 | 7 | 0 | 1 | 305 | 1 | 305 | 0 | 611 | 100 | BAC0536\|oxyRkp\|tr\|C4WZN6\|C4WZN6_KLEP |
| 14986_chromosome | pcoA | *Phytobacter diazotrophicus* | Pd-PT1 | KLPGEK_00119 | BAC0303\|pcoA\|sp\|Q47452\|PCOA_ECOLX | 100 | 605 | 0 | 0 | 1 | 605 | 1 | 605 | 0 | 1255 | 100 | BAC0303\|pcoA\|sp\|Q47452\|PCOA_ECOLX |
| 14986_chromosome | pcoB | *Phytobacter diazotrophicus* | Pd-PT1 | KLPGEK_00120 | BAC0304\|pcoB\|sp\|Q47453\|PCOB_ECOLX | 100 | 296 | 0 | 0 | 3 | 298 | 1 | 296 | 0 | 609 | 99 | BAC0304\|pcoB\|sp\|Q47453\|PCOB_ECOLX |
| 14986_chromosome | pcoC | *Phytobacter diazotrophicus* | Pd-PT1 | KLPGEK_00121 | BAC0305\|pcoC\|sp\|Q47454\|PCOC_ECOLX | 100 | 126 | 0 | 0 | 1 | 126 | 1 | 126 | 1,04E-75 | 256 | 100 | BAC0305\|pcoC\|sp\|Q47454\|PCOC_ECOLX |
| 14986_chromosome | pcoD | *Phytobacter diazotrophicus* | Pd-PT1 | KLPGEK_00122 | BAC0306\|pcoD\|sp\|Q47455\|PCOD_ECOLX | 99.676 | 309 | 1 | 0 | 1 | 309 | 1 | 309 | 0 | 611 | 100 | BAC0306\|pcoD\|sp\|Q47455\|PCOD_ECOLX |
| 14986_chromosome | pcoE | *Phytobacter diazotrophicus* | Pd-PT1 | KLPGEK_00125 | BAC0307\|pcoE\|sp\|Q47459\|PCOE_ECOLX | 90.972 | 144 | 13 | 0 | 1 | 144 | 1 | 144 | 1.94e-83 | 237 | 100 | BAC0307\|pcoE\|sp\|Q47459\|PCOE_ECOLX |
| 14986_chromosome | pcoR | *Phytobacter diazotrophicus* | Pd-PT1 | KLPGEK_00123 | BAC0308\|pcoR\|sp\|Q47456\|PCOR_ECOLX | 99.558 | 226 | 1 | 0 | 1 | 226 | 1 | 226 | 4.31e-167 | 455 | 100 | BAC0308\|pcoR\|sp\|Q47456\|PCOR_ECOLX |
| 14986_chromosome | pcoS | *Phytobacter diazotrophicus* | Pd-PT1 | KLPGEK_00124 | BAC0309\|pcoS\|sp\|Q47457\|PCOS_ECOLX | 98.712 | 466 | 6 | 0 | 1 | 466 | 1 | 466 | 0 | 945 | 100 | BAC0309\|pcoS\|sp\|Q47457\|PCOS_ECOLX |
| 14986_chromosome | phoB | *Phytobacter diazotrophicus* | Pd-PT1 | KLPGEK_02148 | BAC0530\|phoB\|tr\|C4X6T6\|C4X6T6_KLEPN | 90.991 | 222 | 20 | 0 | 1 | 222 | 15 | 236 | 3,26E-136 | 417 | 99 | BAC0530\|phoB\|tr\|C4X6T6\|C4X6T6_KLEPN |
| 14986_chromosome | phoR | *Phytobacter diazotrophicus* | Pd-PT1 | KLPGEK_02147 | BAC0531\|phoR\|tr\|C4X6T5\|C4X6T5_KLEPN | 81.59 | 478 | 87 | 1 | 1 | 477 | 5 | 482 | 0 | 827 | 99 | BAC0531\|phoR\|tr\|C4X6T5\|C4X6T5_KLEPN |
| 14986_chromosome | pitA | *Phytobacter diazotrophicus* | Pd-PT1 | KLPGEK_00951 | BAC0312\|pitA\|sp\|P0AFJ7\|PITA_ECOLI | 85.972 | 499 | 69 | 1 | 1 | 498 | 1 | 499 | 0 | 844 | 100 | BAC0312\|pitA\|sp\|P0AFJ7\|PITA_ECOLI |
| 14986_chromosome | pstA | *Phytobacter diazotrophicus* | Pd-PT1 | KLPGEK_02648 | BAC0315\|pstA\|sp\|P07654\|PSTA_ECOLI | 91.525 | 295 | 25 | 0 | 1 | 295 | 1 | 295 | 0 | 544 | 100 | BAC0315\|pstA\|sp\|P07654\|PSTA_ECOLI |
| 14986_chromosome | pstB | *Phytobacter diazotrophicus* | Pd-PT1 | KLPGEK_02649 | BAC0316\|pstB\|sp\|P0AAH0\|PSTB_ECOLI | 97.276 | 257 | 7 | 0 | 1 | 257 | 1 | 257 | 0 | 526 | 100 | BAC0316\|pstB\|sp\|P0AAH0\|PSTB_ECOLI |
| 14986_chromosome | pstC | *Phytobacter diazotrophicus* | Pd-PT1 | KLPGEK_02647 | BAC0317\|pstC\|sp\|P0AGH8\|PSTC_ECOLI | 94.984 | 319 | 16 | 0 | 1 | 319 | 1 | 319 | 0 | 594 | 100 | BAC0317\|pstC\|sp\|P0AGH8\|PSTC_ECOLI |
| 14986_chromosome | pstS | *Phytobacter diazotrophicus* | Pd-PT1 | KLPGEK_02646 | BAC0318\|pstS\|sp\|P0AG82\|PSTS_ECOLI | 87.861 | 346 | 42 | 0 | 1 | 346 | 1 | 346 | 0 | 602 | 100 | BAC0318\|pstS\|sp\|P0AG82\|PSTS_ECOLI |
| 14986_chromosome | rcnR/yohL | *Phytobacter diazotrophicus* | Pd-PT1 | KLPGEK_03472 | BAC0332\|rcnR/yohL\|sp\|P64530\|RCNR_ECO | 87.778 | 90 | 11 | 0 | 1 | 90 | 1 | 90 | 2,23E-39 | 161 | 100 | BAC0332\|rcnR/yohL\|sp\|P64530\|RCNR_ECOL |
| 14986_chromosome | robA | *Phytobacter diazotrophicus* | Pd-PT1 | KLPGEK_05287 | BAC0334\|robA\|sp\|P0ACI0\|ROB_ECOLI | 81.315 | 289 | 54 | 0 | 1 | 289 | 1 | 289 | 2,26E-164 | 494 | 100 | BAC0334\|robA\|sp\|P0ACI0\|ROB_ECOLI |
| 14986_chromosome | rpoS | *Phytobacter diazotrophicus* | Pd-PT1 | KLPGEK_01412 | BAC0335\|rpoS\|sp\|P35540\|RPOS_SHIFL | 98.788 | 330 | 4 | 0 | 1 | 330 | 1 | 330 | 0 | 652 | 100 | BAC0335\|rpoS\|sp\|P35540\|RPOS_SHIFL |
| 14986_chromosome | silA | *Phytobacter diazotrophicus* | Pd-PT1 | KLPGEK_00112 | BAC0341\|silA\|sp\|Q9ZHC9\|SILA_SALTM | 99.332 | 1048 | 7 | 0 | 1 | 1048 | 1 | 1048 | 0 | 2106 | 100 | BAC0341\|silA\|sp\|Q9ZHC9\|SILA_SALTM |
| 14986_chromosome | silB | *Phytobacter diazotrophicus* | Pd-PT1 | KLPGEK_00111 | BAC0342\|silB\|sp\|Q9ZHD0\|SILB_SALTM | 96.279 | 430 | 16 | 0 | 1 | 430 | 1 | 430 | 0 | 858 | 100 | BAC0342\|silB\|sp\|Q9ZHD0\|SILB_SALTM |
| 14986_chromosome | silC | *Phytobacter diazotrophicus* | Pd-PT1 | KLPGEK_00109 | BAC0343\|silC\|sp\|Q9ZHD2\|SILC_SALTM | 96.746 | 461 | 15 | 0 | 1 | 461 | 1 | 461 | 0 | 908 | 100 | BAC0343\|silC\|sp\|Q9ZHD2\|SILC_SALTM |
| 14986_chromosome | silE | *Phytobacter diazotrophicus* | Pd-PT1 | KLPGEK_00106 | BAC0344\|silE\|sp\|Q9Z4N3\|SILE_SALTM | 80.42 | 143 | 28 | 0 | 1 | 143 | 1 | 143 | 1.19e-84 | 239 | 100 | BAC0344\|silE\|sp\|Q9Z4N3\|SILE_SALTM |
| 14986_chromosome | silF | *Phytobacter diazotrophicus* | Pd-PT1 | KLPGEK_00110 | tr\|R4WBT7\|R4WBT7_KLEPN | 97.436 | 117 | 3 | 0 | 1 | 117 | 1 | 117 | 1.37e-82 | 232 | 100 | tr\|R4WBT7\|R4WBT7_KLEPN |
| 14986_chromosome | silP | *Phytobacter diazotrophicus* | Pd-PT1 | KLPGEK_00114 | BAC0346\|silP\|sp\|Q9ZHC7\|SILP_SALTM | 98.157 | 814 | 14 | 1 | 1 | 813 | 11 | 824 | 0 | 1625 | 100 | BAC0346\|silP\|sp\|Q9ZHC7\|SILP_SALTM |
| 14986_chromosome | silR | *Phytobacter diazotrophicus* | Pd-PT1 | KLPGEK_00108 | BAC0347\|silR\|sp\|Q9ZHD3\|SILR_SALTM | 92.982 | 228 | 14 | 2 | 1 | 226 | 1 | 228 | 1,07E-136 | 419 | 100 | BAC0347\|silR\|sp\|Q9ZHD3\|SILR_SALTM |
| 14986_chromosome | silS | *Phytobacter diazotrophicus* | Pd-PT1 | KLPGEK_00107 | BAC0348\|silS\|sp\|Q9ZHD4\|SILS_SALTM | 92.713 | 494 | 32 | 3 | 1 | 490 | 1 | 494 | 0 | 922 | 99 | BAC0348\|silS\|sp\|Q9ZHD4\|SILS_SALTM |
| 14986_chromosome | smdA | *Phytobacter diazotrophicus* | Pd-PT1 | KLPGEK_01528 | BAC0353\|smdA\|tr\|A7VN01\|A7VN01_SERMA | 81.261 | 587 | 110 | 0 | 1 | 587 | 1 | 587 | 0 | 951 | 100 | BAC0353\|smdA\|tr\|A7VN01\|A7VN01_SERMA |
| 14986_chromosome | sodA | *Phytobacter diazotrophicus* | Pd-PT1 | KLPGEK_02967 | BAC0368\|sodA\|sp\|P00448\|SODM_ECOLI | 97.087 | 206 | 6 | 0 | 1 | 206 | 1 | 206 | 1,32E-136 | 417 | 100 | BAC0368\|sodA\|sp\|P00448\|SODM_ECOLI |
| 14986_chromosome | sodB | *Phytobacter diazotrophicus* | Pd-PT1 | KLPGEK_02534 | BAC0707\|sodB\|sp\|P0AGD3\|SODF_ECOLI | 90.674 | 193 | 18 | 0 | 1 | 193 | 1 | 193 | 2,05E-117 | 367 | 100 | BAC0707\|sodB\|sp\|P0AGD3\|SODF_ECOLI |
| 14986_chromosome | soxR | *Phytobacter diazotrophicus* | Pd-PT1 | KLPGEK_03327 | BAC0370\|soxR\|sp\|P0ACS2\|SOXR_ECOLI | 88.816 | 152 | 17 | 0 | 1 | 152 | 1 | 152 | 7,89E-86 | 281 | 100 | BAC0370\|soxR\|sp\|P0ACS2\|SOXR_ECOLI |
| 14986_chromosome | soxS | *Phytobacter diazotrophicus* | Pd-PT1 | KLPGEK_03328 | BAC0371\|soxS\|sp\|P0A9E2\|SOXS_ECOLI | 90.476 | 105 | 10 | 0 | 1 | 105 | 1 | 105 | 3.8e-69 | 197 | 98 | BAC0371\|soxS\|sp\|P0A9E2\|SOXS_ECOLI |
| 14986_chromosome | sugE | *Phytobacter diazotrophicus* | Pd-PT1 | KLPGEK_00241 | BAC0378\|sugE\|sp\|P69937\|SUGE_ECOLI | 87.5 | 104 | 13 | 0 | 1 | 104 | 1 | 104 | 3.32e-59 | 172 | 99 | BAC0378\|sugE\|sp\|P69937\|SUGE_ECOLI |
| 14986_chromosome | tolC | *Phytobacter diazotrophicus* | Pd-PT1 | KLPGEK_00773 | BAC0393\|tolC\|sp\|P02930\|TOLC_ECOLI | 86.57 | 484 | 61 | 2 | 1 | 480 | 1 | 484 | 0 | 825 | 99 | BAC0393\|tolC\|sp\|P02930\|TOLC_ECOLI |
| 14986_chromosome | ychH | *Phytobacter diazotrophicus* | Pd-PT1 | KLPGEK_03259 | BAC0434\|ychH\|sp\|P0AB49\|YCHH_ECOLI | 88.043 | 92 | 10 | 1 | 1 | 91 | 1 | 92 | 9,57E-32 | 140 | 100 | BAC0434\|ychH\|sp\|P0AB49\|YCHH_ECOLI |
| 14986_chromosome | yieF | *Phytobacter diazotrophicus* | Pd-PT1 | KLPGEK_02656 | BAC0541\|yieF\|sp\|P0AGE6\|YIEF_ECOLI | 86.631 | 187 | 25 | 0 | 1 | 187 | 1 | 187 | 2.32e-122 | 338 | 99 | BAC0541\|yieF\|sp\|P0AGE6\|YIEF_ECOLI |
| 14986_chromosome | zntR/yhdM | *Phytobacter diazotrophicus* | Pd-PT1 | KLPGEK_03842 | BAC0462\|zntR/yhdM\|sp\|P0ACS5\|ZNTR_ECO | 86.861 | 137 | 18 | 0 | 1 | 137 | 1 | 137 | 9.85e-90 | 252 | 99 | BAC0462\|zntR/yhdM\|sp\|P0ACS5\|ZNTR_ECO |
| 14986_chromosome | znuB/yebI | *Phytobacter diazotrophicus* | Pd-PT1 | KLPGEK_03765 | BAC0464\|znuB/yebI\|sp\|P39832\|ZNUB_ECO | 93.103 | 261 | 18 | 0 | 1 | 261 | 1 | 261 | 2,35E-158 | 476 | 100 | BAC0464\|znuB/yebI\|sp\|P39832\|ZNUB_ECOL |
| 14986_chromosome | znuC/yebM | *Phytobacter diazotrophicus* | Pd-PT1 | KLPGEK_03766 | BAC0465\|znuC/yebM\|sp\|P0A9X1\|ZNUC_EC | 88 | 250 | 30 | 0 | 1 | 250 | 1 | 250 | 2,53E-148 | 450 | 99 | BAC0465\|znuC/yebM\|sp\|P0A9X1\|ZNUC_ECO |
| 14986_chromosome | zraR/hydH | *Phytobacter diazotrophicus* | Pd-PT1 | KLPGEK_02406 | BAC0467\|zraR/hydH\|sp\|P14375\|ZRAR_ECO | 83.296 | 443 | 72 | 1 | 1 | 443 | 1 | 441 | 0 | 745 | 100 | BAC0467\|zraR/hydH\|sp\|P14375\|ZRAR_ECOL |
| 14986_chromosome | zupT/ygiE | *Phytobacter diazotrophicus* | Pd-PT1 | KLPGEK_00777 | BAC0469\|zupT/ygiE\|sp\|P0A8H3\|ZUPT_ECO | 88.803 | 259 | 27 | 1 | 1 | 259 | 1 | 257 | 9,00E-142 | 431 | 100 | BAC0469\|zupT/ygiE\|sp\|P0A8H3\|ZUPT_ECOL |
| 14986_chromosome | zur/yjbK | *Phytobacter diazotrophicus* | Pd-PT1 | KLPGEK_03348 | BAC0470\|zur/yjbK\|sp\|P0AC51\|ZUR_ECOLI | 88.304 | 171 | 20 | 0 | 1 | 171 | 1 | 171 | 2.17e-114 | 317 | 100 | BAC0470\|zur/yjbK\|sp\|P0AC51\|ZUR_ECOLI |
| 15009_chromosome | acrA | *Phytobacter ursingii* | Pu-PT2 | FNNHEP_04175 | BAC0005\|acrA\|sp\|P0AE06\|ACRA_ECOLI | 84.461 | 399 | 60 | 1 | 1 | 399 | 1 | 397 | 0 | 647 | 100 | BAC0005\|acrA\|sp\|P0AE06\|ACRA_ECOLI |
| 15009_chromosome | acrB | *Phytobacter ursingii* | Pu-PT2 | FNNHEP_04176 | BAC0006\|acrB\|sp\|P31224\|ACRB_ECOLI | 89.514 | 1049 | 110 | 0 | 1 | 1049 | 1 | 1049 | 0 | 1915 | 100 | BAC0006\|acrB\|sp\|P31224\|ACRB_ECOLI |
| 15009_chromosome | acrD | *Phytobacter ursingii* | Pu-PT2 | FNNHEP_01585 | BAC0563\|acrD\|tr\|Q8ZN77\|Q8ZN77_SALTY | 90.628 | 1035 | 97 | 0 | 1 | 1035 | 1 | 1035 | 0 | 1943 | 99 | BAC0563\|acrD\|tr\|Q8ZN77\|Q8ZN77_SALTY |
| 15009_chromosome | actP/yjcG | *Phytobacter ursingii* | Pu-PT2 | FNNHEP_05063 | BAC0564\|actP/yjcG\|sp\|P32705\|ACTP_ECOL | 91.075 | 549 | 49 | 0 | 1 | 549 | 1 | 549 | 0 | 1011 | 100 | BAC0564\|actP/yjcG\|sp\|P32705\|ACTP_ECOLI |
| 15009_chromosome | arsA | *Phytobacter ursingii* | Pu-PT2 | FNNHEP_02323 | BAC0571\|arsA\|sp\|O50593\|ARSA_ACIMA | 93.986 | 582 | 35 | 0 | 1 | 582 | 1 | 582 | 0 | 1121 | 99 | BAC0571\|arsA\|sp\|O50593\|ARSA_ACIMA |
| 15009_chromosome | arsB | *Phytobacter ursingii* | Pu-PT2 | FNNHEP_00926 | BAC0578\|arsB\|tr\|O50594\|O50594_ACIMU | 87.383 | 428 | 54 | 0 | 1 | 428 | 1 | 428 | 0 | 726 | 99 | BAC0578\|arsB\|tr\|O50594\|O50594_ACIMU |
| 15009_chromosome | arsB | *Phytobacter ursingii* | Pu-PT2 | FNNHEP_02324 | BAC0578\|arsB\|tr\|O50594\|O50594_ACIMU | 96.27 | 429 | 16 | 0 | 1 | 429 | 1 | 429 | 0 | 798 | 100 | BAC0578\|arsB\|tr\|O50594\|O50594_ACIMU |
| 15009_chromosome | arsC | *Phytobacter ursingii* | Pu-PT2 | FNNHEP_00925 | BAC0582\|arsC\|sp\|P08692\|ARSC1_ECOLX | 84.286 | 140 | 22 | 0 | 1 | 140 | 1 | 140 | 4,57E-73 | 251 | 99 | BAC0582\|arsC\|sp\|P08692\|ARSC1_ECOLX |
| 15009_chromosome | arsC | *Phytobacter ursingii* | Pu-PT2 | FNNHEP_02325 | BAC0584\|arsC\|sp\|O50595\|ARSC_ACIMA | 95.035 | 141 | 7 | 0 | 1 | 141 | 1 | 141 | 5.36e-100 | 278 | 100 | BAC0584\|arsC\|sp\|O50595\|ARSC_ACIMA |
| 15009_chromosome | arsD | *Phytobacter ursingii* | Pu-PT2 | FNNHEP_02322 | BAC0587\|arsD\|sp\|P52148\|ARSD2_ECOLX | 91.667 | 120 | 10 | 0 | 1 | 120 | 1 | 120 | 6.37e-83 | 233 | 100 | BAC0587\|arsD\|sp\|P52148\|ARSD2_ECOLX |
| 15009_chromosome | arsR | *Phytobacter ursingii* | Pu-PT2 | FNNHEP_02321 | BAC0591\|arsR\|sp\|P52144\|ARSR2_ECOLX | 89.474 | 114 | 12 | 0 | 3 | 116 | 4 | 117 | 1,83E-57 | 209 | 98 | BAC0591\|arsR\|sp\|P52144\|ARSR2_ECOLX |
| 15009_chromosome | baeR | *Phytobacter ursingii* | Pu-PT2 | FNNHEP_01903 | BAC0039\|baeR\|sp\|P69228\|BAER_ECOLI | 93.333 | 240 | 16 | 0 | 1 | 240 | 1 | 240 | 1,82E-151 | 457 | 100 | BAC0039\|baeR\|sp\|P69228\|BAER_ECOLI |
| 15009_chromosome | bcr | *Phytobacter ursingii* | Pu-PT2 | FNNHEP_01801 | BAC0041\|bcr\|sp\|P28246\|BCR_ECOLI | 86.364 | 396 | 54 | 0 | 1 | 396 | 1 | 396 | 0 | 663 | 99 | BAC0041\|bcr\|sp\|P28246\|BCR_ECOLI |
| 15009_chromosome | bhsA/ycfR/com | *Phytobacter ursingii* | Pu-PT2 | FNNHEP_03288 | BAC0049\|bhsA/ycfR/comC\|sp\|P0AB40\|BHSA | 81.176 | 85 | 16 | 0 | 1 | 85 | 1 | 85 | 8.06e-48 | 142 | 100 | BAC0049\|bhsA/ycfR/comC\|sp\|P0AB40\|BHSA_ |
| 15009_chromosome | copA | *Phytobacter ursingii* | Pu-PT2 | FNNHEP_04153 | BAC0725\|copA\|sp\|Q59385\|COPA_ECOLI | 85.132 | 834 | 123 | 1 | 1 | 833 | 1 | 834 | 0 | 1400 | 100 | BAC0725\|copA\|sp\|Q59385\|COPA_ECOLI |
| 15009_chromosome | corA | *Phytobacter ursingii* | Pu-PT2 | FNNHEP_05225 | BAC0641\|corA\|sp\|P0A2R8\|CORA_SALTY | 95.253 | 316 | 15 | 0 | 1 | 316 | 1 | 316 | 0 | 616 | 100 | BAC0641\|corA\|sp\|P0A2R8\|CORA_SALTY |
| 15009_chromosome | corC | *Phytobacter ursingii* | Pu-PT2 | FNNHEP_03876 | BAC0088\|corC\|sp\|P0A2L3\|CORC_SALTY | 93.836 | 292 | 17 | 1 | 1 | 291 | 1 | 292 | 0 | 528 | 100 | BAC0088\|corC\|sp\|P0A2L3\|CORC_SALTY |
| 15009_chromosome | corD | *Phytobacter ursingii* | Pu-PT2 | FNNHEP_04589 | BAC0644\|corD\|sp\|Q56017\|APAG_SALTY | 85.6 | 125 | 18 | 0 | 1 | 125 | 1 | 125 | 1,25E-61 | 221 | 100 | BAC0644\|corD\|sp\|Q56017\|APAG_SALTY |
| 15009_chromosome | cpxA | *Phytobacter ursingii* | Pu-PT2 | FNNHEP_05349 | BAC0532\|cpxA\|tr\|C4WZK5\|C4WZK5_KLEPN | 94.311 | 457 | 26 | 0 | 1 | 457 | 1 | 457 | 0 | 819 | 100 | BAC0532\|cpxA\|tr\|C4WZK5\|C4WZK5_KLEPN |
| 15009_chromosome | cpxR | *Phytobacter ursingii* | Pu-PT2 | FNNHEP_05348 | BAC0533\|cpxR\|tr\|C4WZK6\|C4WZK6_KLEPN | 96.121 | 232 | 9 | 0 | 1 | 232 | 1 | 232 | 4.62e-155 | 425 | 100 | BAC0533\|cpxR\|tr\|C4WZK6\|C4WZK6_KLEPN |
| 15009_chromosome | cueR/ybbI | *Phytobacter ursingii* | Pu-PT2 | FNNHEP_04152 | BAC0105\|cueR/ybbI\|sp\|P0A9G4\|CUER_ECO | 85.075 | 134 | 20 | 0 | 1 | 134 | 1 | 134 | 9,91E-72 | 244 | 96 | BAC0105\|cueR/ybbI\|sp\|P0A9G4\|CUER_ECO |
| 15009_chromosome | cutE/lnt | *Phytobacter ursingii* | Pu-PT2 | FNNHEP_03877 | BAC0115\|cutE/lnt\|sp\|P23930\|LNT_ECOLI | 83.953 | 511 | 82 | 0 | 1 | 511 | 1 | 511 | 0 | 887 | 99 | BAC0115\|cutE/lnt\|sp\|P23930\|LNT_ECOLI |
| 15009_chromosome | dsbA | *Phytobacter ursingii* | Pu-PT2 | FNNHEP_05419 | BAC0136\|dsbA\|sp\|P0AEG4\|DSBA_ECOLI | 81.25 | 208 | 38 | 1 | 1 | 207 | 1 | 208 | 5.04e-131 | 362 | 100 | BAC0136\|dsbA\|sp\|P0AEG4\|DSBA_ECOLI |
| 15009_chromosome | dsbB | *Phytobacter ursingii* | Pu-PT2 | FNNHEP_02224 | BAC0137\|dsbB\|sp\|P0A6M2\|DSBB_ECOLI | 81.818 | 176 | 32 | 0 | 1 | 176 | 1 | 176 | 2.84e-111 | 310 | 100 | BAC0137\|dsbB\|sp\|P0A6M2\|DSBB_ECOLI |
| 15009_chromosome | dsbC | *Phytobacter ursingii* | Pu-PT2 | FNNHEP_01069 | BAC0138\|dsbC\|sp\|P0AEG6\|DSBC_ECOLI | 81.435 | 237 | 43 | 1 | 1 | 237 | 1 | 236 | 4.6e-150 | 413 | 100 | BAC0138\|dsbC\|sp\|P0AEG6\|DSBC_ECOLI |
| 15009_chromosome | emmdR | *Phytobacter ursingii* | Pu-PT2 | FNNHEP_03465 | BAC0146\|emmdR\|tr\|D5CJ69\|D5CJ69_ENTC | 89.542 | 459 | 48 | 0 | 1 | 459 | 1 | 459 | 0 | 825 | 99 | BAC0146\|emmdR\|tr\|D5CJ69\|D5CJ69_ENTCC |
| 15009_chromosome | emrA | *Phytobacter ursingii* | Pu-PT2 | FNNHEP_01311 | BAC0147\|emrA\|sp\|P27303\|EMRA_ECOLI | 83.077 | 390 | 66 | 0 | 1 | 390 | 1 | 390 | 0 | 660 | 100 | BAC0147\|emrA\|sp\|P27303\|EMRA_ECOLI |
| 15009_chromosome | emrB | *Phytobacter ursingii* | Pu-PT2 | FNNHEP_01310 | BAC0148\|emrB\|sp\|P0AEJ0\|EMRB_ECOLI | 93.625 | 502 | 32 | 0 | 1 | 502 | 1 | 502 | 0 | 938 | 98 | BAC0148\|emrB\|sp\|P0AEJ0\|EMRB_ECOLI |
| 15009_chromosome | emrD | *Phytobacter ursingii* | Pu-PT2 | FNNHEP_00030 | BAC0149\|emrD\|sp\|P31442\|EMRD_ECOLI | 82.741 | 394 | 67 | 1 | 1 | 394 | 1 | 393 | 0 | 570 | 95 | BAC0149\|emrD\|sp\|P31442\|EMRD_ECOLI |
| 15009_chromosome | emrR | *Phytobacter ursingii* | Pu-PT2 | FNNHEP_01312 | BAC0559\|emrR\|sp\|P0ACR9\|MPRA_ECOLI | 90.857 | 175 | 16 | 0 | 1 | 175 | 1 | 175 | 4.55e-121 | 334 | 99 | BAC0559\|emrR\|sp\|P0ACR9\|MPRA_ECOLI |
| 15009_chromosome | fabI | *Phytobacter ursingii* | Pu-PT2 | FNNHEP_02584 | BAC0156\|fabI\|sp\|P0AEK4\|FABI_ECOLI | 93.893 | 262 | 16 | 0 | 1 | 262 | 1 | 262 | 0 | 510 | 100 | BAC0156\|fabI\|sp\|P0AEK4\|FABI_ECOLI |
| 15009_chromosome | fieF/yiip | *Phytobacter ursingii* | Pu-PT2 | FNNHEP_05346 | BAC0167\|fieF/yiip\|sp\|P69380\|FIEF_ECOLI | 87.671 | 292 | 36 | 0 | 1 | 292 | 1 | 292 | 0 | 516 | 99 | BAC0167\|fieF/yiip\|sp\|P69380\|FIEF_ECOLI |
| 15009_chromosome | glpF | *Phytobacter ursingii* | Pu-PT2 | FNNHEP_05001 | BAC0181\|glpF\|sp\|P0AER0\|GLPF_ECOLI | 92.308 | 78 | 6 | 0 | 1 | 78 | 1 | 78 | 2.81e-47 | 147 | 94 | BAC0181\|glpF\|sp\|P0AER0\|GLPF_ECOLI |

| | | | | | | | | | | | | | | | | | | |
|---|---|---|---|---|---|---|---|---|---|---|---|---|---|---|---|---|---|---|
| 15009_chromosome | glpF | *Phytobacter ursingii* | Pu-PT2 | | FNNHEP_05333 | BAC0181\|glpF\|sp\|P0AER0\|GLPF_ECOLI | 89.362 | 282 | 29 | 1 | 1 | 282 | 1 | 281 | 0 | 515 | 100 | BAC0181\|glpF\|sp\|P0AER0\|GLPF_ECOLI |
| 15009_chromosome | ibpA | *Phytobacter ursingii* | Pu-PT2 | | FNNHEP_00018 | BAC0194\|ibpA\|sp\|P0C054\|IBPA_ECOLI | 94.161 | 137 | 8 | 0 | 1 | 137 | 1 | 137 | 1.9e-95 | 266 | 100 | BAC0194\|ibpA\|sp\|P0C054\|IBPA_ECOLI |
| 15009_chromosome | ibpB | *Phytobacter ursingii* | Pu-PT2 | | FNNHEP_00019 | BAC0195\|ibpB\|sp\|P0C058\|IBPB_ECOLI | 80.986 | 142 | 27 | 0 | 1 | 142 | 1 | 142 | 5,01E-70 | 243 | 100 | BAC0195\|ibpB\|sp\|P0C058\|IBPB_ECOLI |
| 15009_chromosome | iclR | *Phytobacter ursingii* | Pu-PT2 | | FNNHEP_05129 | BAC0196\|iclR\|sp\|P16528\|ICLR_ECOLI | 87.591 | 274 | 34 | 0 | 1 | 274 | 1 | 274 | 0 | 496 | 99 | BAC0196\|iclR\|sp\|P16528\|ICLR_ECOLI |
| 15009_chromosome | kexD | *Phytobacter ursingii* | Pu-PT2 | | FNNHEP_03028 | BAC0492\|kexD\|tr\|A6TA71\|A6TA71_KLEP7 | 86.307 | 1037 | 142 | 0 | 1 | 1037 | 1 | 1037 | 0 | 1838 | 99 | BAC0492\|kexD\|tr\|A6TA71\|A6TA71_KLEP7 |
| 15009_chromosome | kpnE | *Phytobacter ursingii* | Pu-PT2 | | FNNHEP_02942 | BAC0476\|kpnE\|tr\|C4X7Z3\|C4X7Z3_KLEPN | 81.667 | 120 | 22 | 0 | 1 | 120 | 1 | 120 | 7.34e-65 | 188 | 100 | BAC0476\|kpnE\|tr\|C4X7Z3\|C4X7Z3_KLEPN |
| 15009_chromosome | kpnF | *Phytobacter ursingii* | Pu-PT2 | | FNNHEP_02941 | BAC0477\|kpnF\|tr\|C4X7Z4\|C4X7Z4_KLEPN | 82.569 | 109 | 19 | 0 | 1 | 109 | 1 | 109 | 1.02e-61 | 179 | 100 | BAC0477\|kpnF\|tr\|C4X7Z4\|C4X7Z4_KLEPN |
| 15009_chromosome | kpnO | *Phytobacter ursingii* | Pu-PT2 | | FNNHEP_01784 | BAC0529\|kpnO\|tr\|C4XBC3\|C4XBC3_KLEPN | 81.333 | 375 | 58 | 3 | 1 | 373 | 1 | 365 | 0 | 603 | 100 | BAC0529\|kpnO\|tr\|C4XBC3\|C4XBC3_KLEPN |
| 15009_chromosome | marA | *Phytobacter ursingii* | Pu-PT2 | | FNNHEP_02864 | BAC0560\|marA\|sp\|P0ACH5\|MARA_ECOLI | 92.126 | 127 | 10 | 0 | 1 | 127 | 1 | 127 | 2,63E-71 | 245 | 100 | BAC0560\|marA\|sp\|P0ACH5\|MARA_ECOLI |
| 15009_chromosome | marR | *Phytobacter ursingii* | Pu-PT2 | | FNNHEP_02863 | BAC0561\|marR\|sp\|P27245\|MARR_ECOLI | 87.5 | 144 | 18 | 0 | 11 | 154 | 1 | 144 | 5,68E-79 | 266 | 94 | BAC0561\|marR\|sp\|P27245\|MARR_ECOLI |
| 15009_chromosome | mdfA/cmr | *Phytobacter ursingii* | Pu-PT2 | | FNNHEP_03686 | BAC0208\|mdfA/cmr\|sp\|P0AEY8\|MDFA_ECO | 86.308 | 409 | 56 | 0 | 1 | 409 | 1 | 409 | 0 | 713 | 99 | BAC0208\|mdfA/cmr\|sp\|P0AEY8\|MDFA_ECOL |
| 15009_chromosome | mdtB/yegN | *Phytobacter ursingii* | Pu-PT2 | | FNNHEP_01907 | BAC0211\|mdtB/yegN\|sp\|P76398\|MDTB_ECO | 89.808 | 1040 | 106 | 0 | 1 | 1040 | 1 | 1040 | 0 | 1830 | 100 | BAC0211\|mdtB/yegN\|sp\|P76398\|MDTB_ECOL |
| 15009_chromosome | mdtC/yegO | *Phytobacter ursingii* | Pu-PT2 | | FNNHEP_01906 | BAC0212\|mdtC/yegO\|sp\|P76399\|MDTC_ECO | 90.049 | 1025 | 102 | 0 | 1 | 1025 | 1 | 1025 | 0 | 1827 | 100 | BAC0212\|mdtC/yegO\|sp\|P76399\|MDTC_ECO |
| 15009_chromosome | mdtG/yceE | *Phytobacter ursingii* | Pu-PT2 | | FNNHEP_03350 | BAC0215\|mdtG/yceE\|sp\|P25744\|MDTG_ECO | 84.328 | 402 | 60 | 1 | 2 | 403 | 5 | 403 | 0 | 660 | 98 | BAC0215\|mdtG/yceE\|sp\|P25744\|MDTG_ECO |
| 15009_chromosome | mdtK/ydhE | *Phytobacter ursingii* | Pu-PT2 | | FNNHEP_03125 | BAC0218\|mdtK/ydhE\|sp\|P37340\|MDTK_ECO | 88.84 | 457 | 51 | 0 | 1 | 457 | 1 | 457 | 0 | 811 | 100 | BAC0218\|mdtK/ydhE\|sp\|P37340\|MDTK_ECOL |
| 15009_chromosome | mgtA | *Phytobacter ursingii* | Pu-PT2 | | FNNHEP_04832 | BAC0087\|mgtA\|sp\|P0ABB8\|ATMA_ECOLI | 85.794 | 901 | 125 | 1 | 1 | 901 | 1 | 898 | 0 | 1608 | 100 | BAC0087\|mgtA\|sp\|P0ABB8\|ATMA_ECOLI |
| 15009_chromosome | mntH/yfeP | *Phytobacter ursingii* | Pu-PT2 | | FNNHEP_01628 | BAC0251\|mntH/yfeP\|sp\|P0A769\|MNTH_ECO | 89.563 | 412 | 43 | 0 | 1 | 412 | 1 | 412 | 0 | 728 | 100 | BAC0251\|mntH/yfeP\|sp\|P0A769\|MNTH_ECOL |
| 15009_chromosome | mntP/yebN | *Phytobacter ursingii* | Pu-PT2 | | FNNHEP_02198 | BAC0252\|mntP/yebN\|sp\|P76264\|MNTP_ECO | 84.409 | 186 | 29 | 0 | 1 | 186 | 1 | 186 | 7,45E-101 | 322 | 99 | BAC0252\|mntP/yebN\|sp\|P76264\|MNTP_ECO |
| 15009_chromosome | mntR | *Phytobacter ursingii* | Pu-PT2 | | FNNHEP_03736 | BAC0253\|mntR\|sp\|P0A9F1\|MNTR_ECOLI | 88.235 | 153 | 17 | 1 | 1 | 152 | 1 | 153 | 2.04e-93 | 263 | 97 | BAC0253\|mntR\|sp\|P0A9F1\|MNTR_ECOLI |
| 15009_chromosome | modA | *Phytobacter ursingii* | Pu-PT2 | | FNNHEP_03794 | BAC0609\|modA\|sp\|P37329\|MODA_ECOLI | 83.922 | 255 | 41 | 0 | 1 | 255 | 1 | 255 | 1,01E-144 | 441 | 99 | BAC0609\|modA\|sp\|P37329\|MODA_ECOLI |
| 15009_chromosome | modB | *Phytobacter ursingii* | Pu-PT2 | | FNNHEP_03793 | BAC0610\|modB\|sp\|P0AF01\|MODB_ECOLI | 92.14 | 229 | 18 | 0 | 1 | 229 | 1 | 229 | 2.25e-140 | 387 | 100 | BAC0610\|modB\|sp\|P0AF01\|MODB_ECOLI |
| 15009_chromosome | modC | *Phytobacter ursingii* | Pu-PT2 | | FNNHEP_03792 | BAC0611\|modC\|sp\|P09833\|MODC_ECOLI | 86.08 | 352 | 49 | 0 | 1 | 352 | 1 | 352 | 0 | 587 | 100 | BAC0611\|modC\|sp\|P09833\|MODC_ECOLI |
| 15009_chromosome | nfsA | *Phytobacter ursingii* | Pu-PT2 | | FNNHEP_03671 | BAC0540\|nfsA\|sp\|P17117\|NFSA_ECOLI | 82.083 | 240 | 43 | 0 | 1 | 240 | 1 | 240 | 1,59E-129 | 402 | 100 | BAC0540\|nfsA\|sp\|P17117\|NFSA_ECOLI |
| 15009_chromosome | nikA | *Phytobacter ursingii* | Pu-PT2 | | FNNHEP_00348 | BAC0270\|nikA\|sp\|P33590\|NIKA_ECOLI | 81.071 | 523 | 99 | 0 | 1 | 523 | 2 | 524 | 0 | 898 | 100 | BAC0270\|nikA\|sp\|P33590\|NIKA_ECOLI |
| 15009_chromosome | nikB | *Phytobacter ursingii* | Pu-PT2 | | FNNHEP_00347 | BAC0271\|nikB\|sp\|P33591\|NIKB_ECOLI | 83.706 | 313 | 51 | 0 | 1 | 313 | 1 | 313 | 0 | 546 | 99 | BAC0271\|nikB\|sp\|P33591\|NIKB_ECOLI |
| 15009_chromosome | nikC | *Phytobacter ursingii* | Pu-PT2 | | FNNHEP_00346 | BAC0272\|nikC\|sp\|P0AFA9\|NIKC_ECOLI | 85.199 | 277 | 41 | 0 | 1 | 277 | 1 | 277 | 9.89e-164 | 451 | 100 | BAC0272\|nikC\|sp\|P0AFA9\|NIKC_ECOLI |
| 15009_chromosome | nikR | *Phytobacter ursingii* | Pu-PT2 | | FNNHEP_00343 | BAC0275\|nikR\|sp\|P0A6Z6\|NIKR_ECOLI | 84.848 | 132 | 20 | 0 | 1 | 132 | 1 | 132 | 3.37e-71 | 206 | 89 | BAC0275\|nikR\|sp\|P0A6Z6\|NIKR_ECOLI |
| 15009_chromosome | oqxA | *Phytobacter ursingii* | Pu-PT2 | | FNNHEP_02354 | BAC0294\|oqxA\|tr\|Q69HW3\|Q69HW3_ECOL | 90.793 | 391 | 36 | 0 | 1 | 391 | 1 | 391 | 0 | 690 | 100 | BAC0294\|oqxA\|tr\|Q69HW3\|Q69HW3_ECOLX |
| 15009_chromosome | oqxB | *Phytobacter ursingii* | Pu-PT2 | | FNNHEP_02353 | BAC0295\|oqxB\|tr\|Q69HW2\|Q69HW2_ECOL | 97.143 | 1050 | 30 | 0 | 1 | 1050 | 1 | 1050 | 0 | 2064 | 100 | BAC0295\|oqxB\|tr\|Q69HW2\|Q69HW2_ECOLX |
| 15009_chromosome | ostA/lptD | *Phytobacter ursingii* | Pu-PT2 | | FNNHEP_04585 | BAC0296\|ostA/lptD\|sp\|P31554\|LPTD_ECOL | 82.015 | 784 | 137 | 3 | 9 | 788 | 1 | 784 | 0 | 1364 | 99 | BAC0296\|ostA/lptD\|sp\|P31554\|LPTD_ECOLI |
| 15009_chromosome | oxyRkp | *Phytobacter ursingii* | Pu-PT2 | | FNNHEP_05293 | BAC0536\|oxyRkp\|tr\|C4WZN6\|C4WZN6_KLE | 97.705 | 305 | 7 | 0 | 1 | 305 | 1 | 305 | 0 | 611 | 100 | BAC0536\|oxyRkp\|tr\|C4WZN6\|C4WZN6_KLEP |
| 15009_chromosome | phoB | *Phytobacter ursingii* | Pu-PT2 | | FNNHEP_03272 | BAC0530\|phoB\|tr\|C4X6T6\|C4X6T6_KLEPN | 90.991 | 222 | 20 | 0 | 1 | 222 | 15 | 236 | 3,26E-136 | 417 | 99 | BAC0530\|phoB\|tr\|C4X6T6\|C4X6T6_KLEPN |
| 15009_chromosome | phoR | *Phytobacter ursingii* | Pu-PT2 | | FNNHEP_03273 | BAC0531\|phoR\|tr\|C4X6T5\|C4X6T5_KLEPN | 80.913 | 482 | 91 | 1 | 1 | 481 | 1 | 482 | 0 | 830 | 99 | BAC0531\|phoR\|tr\|C4X6T5\|C4X6T5_KLEPN |
| 15009_chromosome | pitA | *Phytobacter ursingii* | Pu-PT2 | | FNNHEP_00317 | BAC0312\|pitA\|sp\|P0AFJ7\|PITA_ECOLI | 85.972 | 499 | 69 | 1 | 1 | 498 | 1 | 499 | 0 | 848 | 100 | BAC0312\|pitA\|sp\|P0AFJ7\|PITA_ECOLI |
| 15009_chromosome | pstA | *Phytobacter ursingii* | Pu-PT2 | | FNNHEP_05460 | BAC0315\|pstA\|sp\|P07654\|PSTA_ECOLI | 90.847 | 295 | 27 | 0 | 1 | 295 | 1 | 295 | 0 | 538 | 100 | BAC0315\|pstA\|sp\|P07654\|PSTA_ECOLI |
| 15009_chromosome | pstB | *Phytobacter ursingii* | Pu-PT2 | | FNNHEP_05461 | BAC0316\|pstB\|sp\|P0AAH0\|PSTB_ECOLI | 97.276 | 257 | 7 | 0 | 1 | 257 | 1 | 257 | 0 | 526 | 100 | BAC0316\|pstB\|sp\|P0AAH0\|PSTB_ECOLI |
| 15009_chromosome | pstC | *Phytobacter ursingii* | Pu-PT2 | | FNNHEP_05459 | BAC0317\|pstC\|sp\|P0AGH8\|PSTC_ECOLI | 94.671 | 319 | 17 | 0 | 1 | 319 | 1 | 319 | 0 | 593 | 100 | BAC0317\|pstC\|sp\|P0AGH8\|PSTC_ECOLI |
| 15009_chromosome | pstS | *Phytobacter ursingii* | Pu-PT2 | | FNNHEP_05458 | BAC0318\|pstS\|sp\|P0AG82\|PSTS_ECOLI | 87.861 | 346 | 42 | 0 | 1 | 346 | 1 | 346 | 0 | 602 | 100 | BAC0318\|pstS\|sp\|P0AG82\|PSTS_ECOLI |
| 15009_chromosome | rcnR/yohL | *Phytobacter ursingii* | Pu-PT2 | | FNNHEP_01492 | BAC0332\|rcnR/yohL\|sp\|P64530\|RCNR_ECO | 87.778 | 90 | 11 | 0 | 1 | 90 | 1 | 90 | 2,35E-39 | 161 | 100 | BAC0332\|rcnR/yohL\|sp\|P64530\|RCNR_ECOL |
| 15009_chromosome | robA | *Phytobacter ursingii* | Pu-PT2 | | FNNHEP_04648 | BAC0334\|robA\|sp\|P0ACI0\|ROB_ECOLI | 82.007 | 289 | 52 | 0 | 1 | 289 | 1 | 289 | 0 | 498 | 100 | BAC0334\|robA\|sp\|P0ACI0\|ROB_ECOLI |
| 15009_chromosome | rpoS | *Phytobacter ursingii* | Pu-PT2 | | FNNHEP_01210 | BAC0335\|rpoS\|sp\|P35540\|RPOS_SHIFL | 98.788 | 330 | 4 | 0 | 1 | 330 | 1 | 330 | 0 | 652 | 100 | BAC0335\|rpoS\|sp\|P35540\|RPOS_SHIFL |
| 15009_chromosome | smdA | *Phytobacter ursingii* | Pu-PT2 | | FNNHEP_04210 | BAC0353\|smdA\|tr\|A7VN01\|A7VN01_SERMA | 81.431 | 587 | 109 | 0 | 1 | 587 | 1 | 587 | 0 | 954 | 100 | BAC0353\|smdA\|tr\|A7VN01\|A7VN01_SERMA |
| 15009_chromosome | sodA | *Phytobacter ursingii* | Pu-PT2 | | FNNHEP_05353 | BAC0368\|sodA\|sp\|P00448\|SODM_ECOLI | 96.602 | 206 | 7 | 0 | 1 | 206 | 1 | 206 | 5,55E-137 | 415 | 100 | BAC0368\|sodA\|sp\|P00448\|SODM_ECOLI |
| 15009_chromosome | sodB | *Phytobacter ursingii* | Pu-PT2 | | FNNHEP_03115 | BAC0707\|sodB\|sp\|P0AGD3\|SODF_ECOLI | 90.674 | 193 | 18 | 0 | 1 | 193 | 1 | 193 | 4.61e-133 | 366 | 100 | BAC0707\|sodB\|sp\|P0AGD3\|SODF_ECOLI |
| 15009_chromosome | soxR | *Phytobacter ursingii* | Pu-PT2 | | FNNHEP_05072 | BAC0370\|soxR\|sp\|P0ACS2\|SOXR_ECOLI | 90.132 | 152 | 15 | 0 | 1 | 152 | 1 | 152 | 3.24e-102 | 285 | 100 | BAC0370\|soxR\|sp\|P0ACS2\|SOXR_ECOLI |
| 15009_chromosome | soxS | *Phytobacter ursingii* | Pu-PT2 | | FNNHEP_05073 | BAC0371\|soxS\|sp\|P0A9E2\|SOXS_ECOLI | 90.476 | 105 | 10 | 0 | 1 | 105 | 1 | 105 | 4.9e-69 | 197 | 98 | BAC0371\|soxS\|sp\|P0A9E2\|SOXS_ECOLI |
| 15009_chromosome | sugE | *Phytobacter ursingii* | Pu-PT2 | | FNNHEP_04944 | BAC0378\|sugE\|sp\|P69937\|SUGE_ECOLI | 86.538 | 104 | 14 | 0 | 1 | 104 | 1 | 104 | 1.65e-58 | 171 | 99 | BAC0378\|sugE\|sp\|P69937\|SUGE_ECOLI |
| 15009_chromosome | tolC | *Phytobacter ursingii* | Pu-PT2 | | FNNHEP_00788 | BAC0393\|tolC\|sp\|P02930\|TOLC_ECOLI | 86.777 | 484 | 60 | 2 | 1 | 480 | 1 | 484 | 0 | 823 | 99 | BAC0393\|tolC\|sp\|P02930\|TOLC_ECOLI |
| 15009_chromosome | ychH | *Phytobacter ursingii* | Pu-PT2 | | FNNHEP_02487 | BAC0434\|ychH\|sp\|P0AB49\|YCHH_ECOLI | 86.957 | 92 | 11 | 1 | 1 | 91 | 1 | 92 | 1,89E-30 | 139 | 100 | BAC0434\|ychH\|sp\|P0AB49\|YCHH_ECOLI |
| 15009_chromosome | yieF | *Phytobacter ursingii* | Pu-PT2 | | FNNHEP_05467 | BAC0541\|yieF\|sp\|P0AGE6\|YIEF_ECOLI | 83.422 | 187 | 31 | 0 | 1 | 187 | 1 | 187 | 8,88E-103 | 327 | 99 | BAC0541\|yieF\|sp\|P0AGE6\|YIEF_ECOLI |
| 15009_chromosome | zntR/yhdM | *Phytobacter ursingii* | Pu-PT2 | | FNNHEP_00524 | BAC0462\|zntR/yhdM\|sp\|P0ACS5\|ZNTR_ECO | 86.429 | 140 | 19 | 0 | 1 | 140 | 1 | 140 | 8.27e-91 | 255 | 99 | BAC0462\|zntR/yhdM\|sp\|P0ACS5\|ZNTR_ECO |
| 15009_chromosome | znuB/yebI | *Phytobacter ursingii* | Pu-PT2 | | FNNHEP_02156 | BAC0464\|znuB/yebI\|sp\|P39832\|ZNUB_ECO | 92.337 | 261 | 20 | 0 | 1 | 261 | 1 | 261 | 7,69E-158 | 475 | 100 | BAC0464\|znuB/yebI\|sp\|P39832\|ZNUB_ECOL |
| 15009_chromosome | znuC/yebM | *Phytobacter ursingii* | Pu-PT2 | | FNNHEP_02157 | BAC0465\|znuC/yebM\|sp\|P0A9X1\|ZNUC_EC | 88 | 250 | 30 | 0 | 1 | 250 | 1 | 250 | 6,78E-149 | 449 | 99 | BAC0465\|znuC/yebM\|sp\|P0A9X1\|ZNUC_ECO |
| 15009_chromosome | zraR/hydH | *Phytobacter ursingii* | Pu-PT2 | | FNNHEP_05144 | BAC0467\|zraR/hydH\|sp\|P14375\|ZRAR_ECO | 81.982 | 444 | 76 | 2 | 1 | 443 | 1 | 441 | 0 | 733 | 100 | BAC0467\|zraR/hydH\|sp\|P14375\|ZRAR_ECOL |
| 15009_chromosome | zupT/ygiE | *Phytobacter ursingii* | Pu-PT2 | | FNNHEP_00784 | BAC0469\|zupT/ygiE\|sp\|P0A8H3\|ZUPT_ECO | 88.803 | 259 | 27 | 1 | 1 | 259 | 1 | 257 | 9,10E-142 | 431 | 100 | BAC0469\|zupT/ygiE\|sp\|P0A8H3\|ZUPT_ECOL |
| 15009_chromosome | zur/yjbK | *Phytobacter ursingii* | Pu-PT2 | | FNNHEP_05090 | BAC0470\|zur/yjbK\|sp\|P0AC51\|ZUR_ECOLI | 88.304 | 171 | 20 | 0 | 1 | 171 | 1 | 171 | 1.9e-114 | 317 | 100 | BAC0470\|zur/yjbK\|sp\|P0AC51\|ZUR_ECOLI |
| 15009_plasmid_AA831 | arsA | *Phytobacter ursingii* | Pu-PT2 | 2 | OCGMAH_0008 | BAC0030\|arsA\|sp\|P52145\|ARSA2_ECOLX | 98.971 | 583 | 6 | 0 | 1 | 583 | 1 | 583 | 0 | 1177 | 100 | BAC0030\|arsA\|sp\|P52145\|ARSA2_ECOLX |
| 15009_plasmid_AA831 | arsB | *Phytobacter ursingii* | Pu-PT2 | 2 | OCGMAH_0009 | BAC0576\|arsB\|sp\|P52146\|ARSB2_ECOLX | 99.534 | 429 | 2 | 0 | 1 | 429 | 1 | 429 | 0 | 822 | 100 | BAC0576\|arsB\|sp\|P52146\|ARSB2_ECOLX |
| 15009_plasmid_AA831 | arsC | *Phytobacter ursingii* | Pu-PT2 | 2 | OCGMAH_0010 | BAC0583\|arsC\|sp\|P52147\|ARSC2_ECOLX | 99.291 | 141 | 1 | 0 | 1 | 141 | 1 | 141 | 1.43e-102 | 285 | 100 | BAC0583\|arsC\|sp\|P52147\|ARSC2_ECOLX |
| 15009_plasmid_AA831 | arsD | *Phytobacter ursingii* | Pu-PT2 | 2 | OCGMAH_0007 | BAC0587\|arsD\|sp\|P52148\|ARSD2_ECOLX | 98.333 | 120 | 2 | 0 | 1 | 120 | 1 | 120 | 1,76E-71 | 245 | 100 | BAC0587\|arsD\|sp\|P52148\|ARSD2_ECOLX |
| 15009_plasmid_AA831 | arsR | *Phytobacter ursingii* | Pu-PT2 | 2 | OCGMAH_0006 | BAC0591\|arsR\|sp\|P52144\|ARSR2_ECOLX | 100 | 117 | 0 | 0 | 1 | 117 | 1 | 117 | 2.09e-84 | 237 | 100 | BAC0591\|arsR\|sp\|P52144\|ARSR2_ECOLX |
| 15009_plasmid_AA831 | chrA | *Phytobacter ursingii* | Pu-PT2 | 2 | OCGMAH_0123 | tr\|A0ABN6LZT4\|A0ABN6LZT4_9ENTR | 100 | 459 | 0 | 0 | 1 | 459 | 1 | 459 | 0 | 901 | 100 | tr\|A0ABN6LZT4\|A0ABN6LZT4_9ENTR |
| 15009_plasmid_AA831 | chrB | *Phytobacter ursingii* | Pu-PT2 | 2 | OCGMAH_0122 | tr\|A0ABN6LZX9\|A0ABN6LZX9_9ENTR | 100 | 325 | 0 | 0 | 1 | 325 | 1 | 325 | 0 | 665 | 100 | tr\|A0ABN6LZX9\|A0ABN6LZX9_9ENTR |
| 15009_plasmid_AA831 | merA | *Phytobacter ursingii* | Pu-PT2 | 2 | OCGMAH_0019 | sp\|Q51772\|MERA_PSEFL | 99.635 | 548 | 2 | 0 | 1 | 548 | 1 | 548 | 0 | 1105 | 100 | sp\|Q51772\|MERA_PSEFL |
| 15009_plasmid_AA831 | merD | *Phytobacter ursingii* | Pu-PT2 | 2 | OCGMAH_0018 | BAC0666\|merD\|tr\|O66018\|O66018_PSEST | 98.347 | 121 | 2 | 0 | 1 | 121 | 1 | 121 | 8.27e-83 | 233 | 100 | BAC0666\|merD\|tr\|O66018\|O66018_PSEST |
| 15009_plasmid_AA831 | merE | *Phytobacter ursingii* | Pu-PT2 | 2 | OCGMAH_0017 | BAC0672\|merE\|tr\|Q79BE4\|Q79BE4_PSEST | 100 | 78 | 0 | 0 | 1 | 78 | 1 | 78 | 3,10E-38 | 157 | 100 | BAC0672\|merE\|tr\|Q79BE4\|Q79BE4_PSEST |
| 15009_plasmid_AA831 | merF | *Phytobacter ursingii* | Pu-PT2 | 2 | OCGMAH_0020 | BAC0228\|merF\|tr\|Q2QCN0\|Q2QCN0_9PSED | 100 | 81 | 0 | 0 | 1 | 81 | 1 | 81 | 8,24E-40 | 159 | 100 | BAC0228\|merF\|tr\|Q2QCN0\|Q2QCN0_9PSED |
| 15009_plasmid_AA831 | merP | *Phytobacter ursingii* | Pu-PT2 | 2 | OCGMAH_0021 | sp\|Q51770\|MERP_PSEFL | 100 | 91 | 0 | 0 | 1 | 91 | 1 | 91 | 4.01e-62 | 179 | 100 | sp\|Q51770\|MERP_PSEFL |
| 15009_plasmid_AA831 | merR2 | *Phytobacter ursingii* | Pu-PT2 | 2 | OCGMAH_0023 | BAC0688\|merR2\|tr\|Q79B70\|Q79B70_PSEST | 94.444 | 144 | 8 | 0 | 1 | 144 | 1 | 144 | 1,18E-85 | 283 | 100 | BAC0688\|merR2\|tr\|Q79B70\|Q79B70_PSEST |
| 15009_plasmid_AA831 | merT | *Phytobacter ursingii* | Pu-PT2 | 2 | OCGMAH_0022 | sp\|Q51769\|MERT_PSEFL | 99.138 | 116 | 1 | 0 | 1 | 116 | 1 | 116 | 4,95E-63 | 223 | 100 | sp\|Q51769\|MERT_PSEFL |
| 15009_plasmid_AA831 | ncrA | *Phytobacter ursingii* | Pu-PT2 | 2 | OCGMAH_0118 | BAC0263\|ncrA\|tr\|Q06VT3\|Q06VT3_9BACT | 100 | 432 | 0 | 0 | 1 | 432 | 1 | 432 | 0 | 865 | 100 | BAC0263\|ncrA\|tr\|Q06VT3\|Q06VT3_9BACT |
| 15009_plasmid_AA831 | ncrB | *Phytobacter ursingii* | Pu-PT2 | 2 | OCGMAH_0117 | BAC0264\|ncrB\|tr\|Q06VT2\|Q06VT2_9BACT | 100 | 89 | 0 | 0 | 1 | 89 | 1 | 89 | 1.15e-61 | 177 | 100 | BAC0264\|ncrB\|tr\|Q06VT2\|Q06VT2_9BACT |
| 15009_plasmid_AA831 | ncrC | *Phytobacter ursingii* | Pu-PT2 | 2 | OCGMAH_0116 | BAC0265\|ncrC\|tr\|D5CKG5\|D5CKG5_ENTCC | 100 | 376 | 0 | 0 | 1 | 376 | 1 | 376 | 0 | 768 | 100 | BAC0265\|ncrC\|tr\|D5CKG5\|D5CKG5_ENTCC |
| 15009_plasmid_AA831 | ncrY | *Phytobacter ursingii* | Pu-PT2 | 2 | OCGMAH_0115 | BAC0266\|ncrY\|tr\|Q06VT0\|Q06VT0_9BACT | 100 | 136 | 0 | 0 | 1 | 136 | 5 | 140 | 1,67E-85 | 282 | 100 | BAC0266\|ncrY\|tr\|Q06VT0\|Q06VT0_9BACT |
| 15009_plasmid_AA831 | pcoA | *Phytobacter ursingii* | Pu-PT2 | 2 | OCGMAH_0064 | BAC0303\|pcoA\|sp\|Q47452\|PCOA_ECOLX | 100 | 605 | 0 | 0 | 1 | 605 | 1 | 605 | 0 | 1255 | 100 | BAC0303\|pcoA\|sp\|Q47452\|PCOA_ECOLX |
| 15009_plasmid_AA831 | pcoB | *Phytobacter ursingii* | Pu-PT2 | 2 | OCGMAH_0063 | BAC0304\|pcoB\|sp\|Q47453\|PCOB_ECOLX | 99.662 | 296 | 1 | 0 | 3 | 298 | 1 | 296 | 0 | 608 | 99 | BAC0304\|pcoB\|sp\|Q47453\|PCOB_ECOLX |
| 15009_plasmid_AA831 | pcoC | *Phytobacter ursingii* | Pu-PT2 | 2 | OCGMAH_0062 | BAC0305\|pcoC\|sp\|Q47454\|PCOC_ECOLX | 100 | 126 | 0 | 0 | 1 | 126 | 1 | 126 | 1,04E-75 | 256 | 100 | BAC0305\|pcoC\|sp\|Q47454\|PCOC_ECOLX |
| 15009_plasmid_AA831 | pcoD | *Phytobacter ursingii* | Pu-PT2 | 2 | OCGMAH_0061 | BAC0306\|pcoD\|sp\|Q47455\|PCOD_ECOLX | 100 | 309 | 0 | 0 | 1 | 309 | 1 | 309 | 0 | 612 | 100 | BAC0306\|pcoD\|sp\|Q47455\|PCOD_ECOLX |
| 15009_plasmid_AA831 | pcoE | *Phytobacter ursingii* | Pu-PT2 | 2 | OCGMAH_0058 | BAC0307\|pcoE\|sp\|Q47459\|PCOE_ECOLX | 90.972 | 144 | 13 | 0 | 1 | 144 | 1 | 144 | 1.94e-83 | 237 | 100 | BAC0307\|pcoE\|sp\|Q47459\|PCOE_ECOLX |
| 15009_plasmid_AA831 | pcoR | *Phytobacter ursingii* | Pu-PT2 | 2 | OCGMAH_0060 | BAC0308\|pcoR\|sp\|Q47456\|PCOR_ECOLX | 100 | 226 | 0 | 0 | 1 | 226 | 1 | 226 | 6,75E-153 | 457 | 100 | BAC0308\|pcoR\|sp\|Q47456\|PCOR_ECOLX |
| 15009_plasmid_AA831 | pcoS | *Phytobacter ursingii* | Pu-PT2 | 2 | OCGMAH_0059 | BAC0309\|pcoS\|sp\|Q47457\|PCOS_ECOLX | 98.712 | 466 | 6 | 0 | 1 | 466 | 1 | 466 | 0 | 945 | 100 | BAC0309\|pcoS\|sp\|Q47457\|PCOS_ECOLX |
| 15009_plasmid_AA831 | silA | *Phytobacter ursingii* | Pu-PT2 | 2 | OCGMAH_0071 | BAC0341\|silA\|sp\|Q9ZHC9\|SILA_SALTM | 99.141 | 1048 | 9 | 0 | 1 | 1048 | 1 | 1048 | 0 | 2103 | 100 | BAC0341\|silA\|sp\|Q9ZHC9\|SILA_SALTM |
| 15009_plasmid_AA831 | silB | *Phytobacter ursingii* | Pu-PT2 | 2 | OCGMAH_0072 | BAC0342\|silB\|sp\|Q9ZHD0\|SILB_SALTM | 96.047 | 430 | 17 | 0 | 1 | 430 | 1 | 430 | 0 | 857 | 100 | BAC0342\|silB\|sp\|Q9ZHD0\|SILB_SALTM |
| 15009_plasmid_AA831 | silC | *Phytobacter ursingii* | Pu-PT2 | 2 | OCGMAH_0074 | BAC0343\|silC\|sp\|Q9ZHD2\|SILC_SALTM | 96.529 | 461 | 16 | 0 | 102 | 562 | 1 | 461 | 0 | 906 | 82 | BAC0343\|silC\|sp\|Q9ZHD2\|SILC_SALTM |
| 15009_plasmid_AA831 | silE | *Phytobacter ursingii* | Pu-PT2 | 2 | OCGMAH_0077 | BAC0344\|silE\|sp\|Q9Z4N3\|SILE_SALTM | 85.315 | 143 | 21 | 0 | 1 | 143 | 1 | 143 | 1,68E-72 | 249 | 100 | BAC0344\|silE\|sp\|Q9Z4N3\|SILE_SALTM |
| 15009_plasmid_AA831 | silF | *Phytobacter ursingii* | Pu-PT2 | 2 | OCGMAH_0073 | tr\|R4WBT7\|R4WBT7_KLEPN | 97.436 | 117 | 3 | 0 | 1 | 117 | 1 | 117 | 1.37e-82 | 232 | 100 | tr\|R4WBT7\|R4WBT7_KLEPN |
| 15009_plasmid_AA831 | silP | *Phytobacter ursingii* | Pu-PT2 | 2 | OCGMAH_0069 | BAC0346\|silP\|sp\|Q9ZHC7\|SILP_SALTM | 97.052 | 814 | 23 | 1 | 1 | 813 | 11 | 824 | 0 | 1610 | 100 | BAC0346\|silP\|sp\|Q9ZHC7\|SILP_SALTM |
| 15009_plasmid_AA831 | silR | *Phytobacter ursingii* | Pu-PT2 | 2 | OCGMAH_0075 | BAC0347\|silR\|sp\|Q9ZHD3\|SILR_SALTM | 92.021 | 188 | 13 | 2 | 1 | 186 | 41 | 228 | 3,79E-106 | 340 | 100 | BAC0347\|silR\|sp\|Q9ZHD3\|SILR_SALTM |
| 15009_plasmid_AA831 | silS | *Phytobacter ursingii* | Pu-PT2 | 2 | OCGMAH_0076 | BAC0348\|silS\|sp\|Q9ZHD4\|SILS_SALTM | 92.915 | 494 | 31 | 3 | 1 | 490 | 1 | 494 | 0 | 923 | 99 | BAC0348\|silS\|sp\|Q9ZHD4\|SILS_SALTM |
| 15123_plasmid_0 | merA | *Phytobacter diazotrophicus* | Pd-PT1 | 1 | IAGJFF_0088 | sp\|P94702\|MERA_ENTAG | 99.465 | 561 | 3 | 0 | 1 | 561 | 1 | 561 | 0 | 1131 | 100 | sp\|P94702\|MERA_ENTAG |
| 15123_plasmid_0 | merC | *Phytobacter diazotrophicus* | Pd-PT1 | 1 | IAGJFF_0087 | BAC0664\|merC\|tr\|O66048\|O66048_PSEST | 80.142 | 141 | 28 | 0 | 1 | 141 | 1 | 141 | 2,01E-63 | 226 | 100 | BAC0664\|merC\|tr\|O66048\|O66048_PSEST |

| | | | | | | | | | | | | | | | | | | |
|---|---|---|---|---|---|---|---|---|---|---|---|---|---|---|---|---|---|---|
| 15123_plasmid_0 | merD | *Phytobacter diazotrophicus* | Pd-PT1 | 1 | IAGJFF_0089 | sp\|P0A2Q7\|MERD_ENTAG | 100 | 121 | 0 | 0 | 1 | 121 | 1 | 121 | 1.72e-83 | 235 | 100 | sp\|P0A2Q7\|MERD_ENTAG |
| 15123_plasmid_0 | merE | *Phytobacter diazotrophicus* | Pd-PT1 | 1 | IAGJFF_0090 | BAC0672\|merE\|tr\|Q79BE4\|Q79BE4_PSEST | 96.154 | 78 | 3 | 0 | 1 | 78 | 1 | 78 | 2,00E-51 | 150 | 100 | BAC0672\|merE\|tr\|Q79BE4\|Q79BE4_PSEST |
| 15123_plasmid_0 | merP | *Phytobacter diazotrophicus* | Pd-PT1 | 1 | IAGJFF_0086 | sp\|P0A218\|MERP_ENTCL | 100 | 91 | 0 | 0 | 1 | 91 | 1 | 91 | 9,90E-49 | 182 | 100 | sp\|P0A218\|MERP_ENTCL |
| 15123_plasmid_0 | merR | *Phytobacter diazotrophicus* | Pd-PT1 | 1 | IAGJFF_0084 | BAC0689\|merR\|tr\|Q934S8\|Q934S8_THIFE | 88.742 | 151 | 17 | 0 | 1 | 151 | 1 | 151 | 1.76e-98 | 275 | 100 | BAC0689\|merR\|tr\|Q934S8\|Q934S8_THIFE |
| 15123_plasmid_0 | merT | *Phytobacter diazotrophicus* | Pd-PT1 | 1 | IAGJFF_0085 | sp\|P94700\|MERT_ENTAG | 100 | 120 | 0 | 0 | 2 | 121 | 7 | 126 | 2.75e-84 | 237 | 99 | sp\|P94700\|MERT_ENTAG |
| 15123_chromosome | acrA | *Phytobacter diazotrophicus* | Pd-PT1 | | MONEIB_00898 | BAC0005\|acrA\|sp\|P0AE06\|ACRA_ECOLI | 84.171 | 398 | 62 | 1 | 1 | 398 | 1 | 397 | 0 | 642 | 100 | BAC0005\|acrA\|sp\|P0AE06\|ACRA_ECOLI |
| 15123_chromosome | acrB | *Phytobacter diazotrophicus* | Pd-PT1 | | MONEIB_00897 | BAC0006\|acrB\|sp\|P31224\|ACRB_ECOLI | 89.228 | 1049 | 113 | 0 | 1 | 1049 | 1 | 1049 | 0 | 1907 | 100 | BAC0006\|acrB\|sp\|P31224\|ACRB_ECOLI |
| 15123_chromosome | acrD | *Phytobacter diazotrophicus* | Pd-PT1 | | MONEIB_03231 | BAC0563\|acrD\|tr\|Q8ZN77\|Q8ZN77_SALTY | 90.725 | 1035 | 96 | 0 | 1 | 1035 | 1 | 1035 | 0 | 1945 | 99 | BAC0563\|acrD\|tr\|Q8ZN77\|Q8ZN77_SALTY |
| 15123_chromosome | actP/yjcG | *Phytobacter diazotrophicus* | Pd-PT1 | | MONEIB_04869 | BAC0564\|actP/yjcG\|sp\|P32705\|ACTP_ECOL | 90.71 | 549 | 51 | 0 | 1 | 549 | 1 | 549 | 0 | 1009 | 100 | BAC0564\|actP/yjcG\|sp\|P32705\|ACTP_ECOLI |
| 15123_chromosome | arsB | *Phytobacter diazotrophicus* | Pd-PT1 | | MONEIB_03675 | BAC0577\|arsB\|sp\|P74985\|ARSB_YEREN | 90.443 | 429 | 41 | 0 | 1 | 429 | 1 | 429 | 0 | 769 | 100 | BAC0577\|arsB\|sp\|P74985\|ARSB_YEREN |
| 15123_chromosome | arsC | *Phytobacter diazotrophicus* | Pd-PT1 | | MONEIB_02819 | BAC0584\|arsC\|sp\|O50595\|ARSC_ACIMA | 92.199 | 141 | 11 | 0 | 1 | 141 | 1 | 141 | 3,26E-80 | 269 | 100 | BAC0584\|arsC\|sp\|O50595\|ARSC_ACIMA |
| 15123_chromosome | arsC | *Phytobacter diazotrophicus* | Pd-PT1 | | MONEIB_03676 | BAC0584\|arsC\|sp\|O50595\|ARSC_ACIMA | 83.688 | 141 | 23 | 0 | 1 | 141 | 1 | 141 | 3,01E-75 | 256 | 100 | BAC0584\|arsC\|sp\|O50595\|ARSC_ACIMA |
| 15123_chromosome | arsH | *Phytobacter diazotrophicus* | Pd-PT1 | | MONEIB_03673 | BAC0034\|arsH\|tr\|E8PS81\|E8PS81_YERPE | 92.241 | 232 | 18 | 0 | 1 | 232 | 1 | 232 | 7,10E-150 | 450 | 100 | BAC0034\|arsH\|tr\|E8PS81\|E8PS81_YERPE |
| 15123_chromosome | arsR | *Phytobacter diazotrophicus* | Pd-PT1 | | MONEIB_03674 | BAC0588\|arsR\|tr\|P74986\|P74986_YEREN | 82.178 | 101 | 17 | 1 | 1 | 100 | 1 | 101 | 9.43e-59 | 172 | 94 | BAC0588\|arsR\|tr\|P74986\|P74986_YEREN |
| 15123_chromosome | baeR | *Phytobacter diazotrophicus* | Pd-PT1 | | MONEIB_04518 | BAC0039\|baeR\|sp\|P69228\|BAER_ECOLI | 93.75 | 240 | 15 | 0 | 1 | 240 | 1 | 240 | 7,63E-154 | 461 | 100 | BAC0039\|baeR\|sp\|P69228\|BAER_ECOLI |
| 15123_chromosome | bcr | *Phytobacter diazotrophicus* | Pd-PT1 | | MONEIB_03554 | BAC0041\|bcr\|sp\|P28246\|BCR_ECOLI | 85.859 | 396 | 56 | 0 | 1 | 396 | 1 | 396 | 0 | 662 | 99 | BAC0041\|bcr\|sp\|P28246\|BCR_ECOLI |
| 15123_chromosome | bhsA/ycfR/com | *Phytobacter diazotrophicus* | Pd-PT1 | | MONEIB_01978 | BAC0049\|bhsA/ycfR/comC\|sp\|P0AB40\|BHSA | 81.176 | 85 | 16 | 0 | 1 | 85 | 1 | 85 | 2,21E-31 | 141 | 100 | BAC0049\|bhsA/ycfR/comC\|sp\|P0AB40\|BHSA_ |
| 15123_chromosome | copA | *Phytobacter diazotrophicus* | Pd-PT1 | | MONEIB_02962 | BAC0725\|copA\|sp\|Q59385\|COPA_ECOLI | 85.252 | 834 | 122 | 1 | 1 | 833 | 1 | 834 | 0 | 1394 | 100 | BAC0725\|copA\|sp\|Q59385\|COPA_ECOLI |
| 15123_chromosome | corA | *Phytobacter diazotrophicus* | Pd-PT1 | | MONEIB_01689 | BAC0641\|corA\|sp\|P0A2R8\|CORA_SALTY | 95.253 | 316 | 15 | 0 | 1 | 316 | 1 | 316 | 0 | 616 | 100 | BAC0641\|corA\|sp\|P0A2R8\|CORA_SALTY |
| 15123_chromosome | corC | *Phytobacter diazotrophicus* | Pd-PT1 | | MONEIB_01831 | BAC0088\|corC\|sp\|P0A2L3\|CORC_SALTY | 93.836 | 292 | 17 | 1 | 1 | 291 | 1 | 292 | 0 | 529 | 100 | BAC0088\|corC\|sp\|P0A2L3\|CORC_SALTY |
| 15123_chromosome | corD | *Phytobacter diazotrophicus* | Pd-PT1 | | MONEIB_05367 | BAC0644\|corD\|sp\|Q56017\|APAG_SALTY | 84.8 | 125 | 19 | 0 | 1 | 125 | 1 | 125 | 2.34e-77 | 220 | 100 | BAC0644\|corD\|sp\|Q56017\|APAG_SALTY |
| 15123_chromosome | cpxA | *Phytobacter diazotrophicus* | Pd-PT1 | | MONEIB_04096 | BAC0532\|cpxA\|tr\|C4WZK5\|C4WZK5_KLEPN | 94.53 | 457 | 25 | 0 | 1 | 457 | 1 | 457 | 0 | 822 | 100 | BAC0532\|cpxA\|tr\|C4WZK5\|C4WZK5_KLEPN |
| 15123_chromosome | cpxR | *Phytobacter diazotrophicus* | Pd-PT1 | | MONEIB_04095 | BAC0533\|cpxR\|tr\|C4WZK6\|C4WZK6_KLEPN | 96.121 | 232 | 9 | 0 | 1 | 232 | 1 | 232 | 4.62e-155 | 425 | 100 | BAC0533\|cpxR\|tr\|C4WZK6\|C4WZK6_KLEPN |
| 15123_chromosome | cueR/ybbI | *Phytobacter diazotrophicus* | Pd-PT1 | | MONEIB_02920 | BAC0105\|cueR/ybbI\|sp\|P0A9G4\|CUER_ECO | 84.328 | 134 | 21 | 0 | 1 | 134 | 1 | 134 | 2.71e-86 | 243 | 97 | BAC0105\|cueR/ybbI\|sp\|P0A9G4\|CUER_ECOL |
| 15123_chromosome | cutA | *Phytobacter diazotrophicus* | Pd-PT1 | | MONEIB_04010 | BAC0113\|cutA\|sp\|P69488\|CUTA_ECOLI | 80.392 | 102 | 20 | 0 | 6 | 107 | 11 | 112 | 8.94e-61 | 177 | 95 | BAC0113\|cutA\|sp\|P69488\|CUTA_ECOLI |
| 15123_chromosome | cutE/lnt | *Phytobacter diazotrophicus* | Pd-PT1 | | MONEIB_01832 | BAC0115\|cutE/lnt\|sp\|P23930\|LNT_ECOLI | 83.398 | 512 | 85 | 0 | 1 | 512 | 1 | 512 | 0 | 882 | 100 | BAC0115\|cutE/lnt\|sp\|P23930\|LNT_ECOLI |
| 15123_chromosome | dsbA | *Phytobacter diazotrophicus* | Pd-PT1 | | MONEIB_04156 | BAC0136\|dsbA\|sp\|P0AEG4\|DSBA_ECOLI | 80.769 | 208 | 39 | 1 | 1 | 207 | 1 | 208 | 3,51E-114 | 360 | 100 | BAC0136\|dsbA\|sp\|P0AEG4\|DSBA_ECOLI |
| 15123_chromosome | dsbB | *Phytobacter diazotrophicus* | Pd-PT1 | | MONEIB_00978 | BAC0137\|dsbB\|sp\|P0A6M2\|DSBB_ECOLI | 82.955 | 176 | 30 | 0 | 1 | 176 | 1 | 176 | 1.18e-112 | 313 | 100 | BAC0137\|dsbB\|sp\|P0A6M2\|DSBB_ECOLI |
| 15123_chromosome | dsbC | *Phytobacter diazotrophicus* | Pd-PT1 | | MONEIB_03336 | BAC0138\|dsbC\|sp\|P0AEG6\|DSBC_ECOLI | 82.278 | 237 | 41 | 1 | 1 | 237 | 1 | 236 | 5,42E-135 | 412 | 100 | BAC0138\|dsbC\|sp\|P0AEG6\|DSBC_ECOLI |
| 15123_chromosome | emmdR | *Phytobacter diazotrophicus* | Pd-PT1 | | MONEIB_00044 | BAC0146\|emmdR\|tr\|D5CJ69\|D5CJ69_ENTC | 89.542 | 459 | 48 | 0 | 1 | 459 | 1 | 459 | 0 | 825 | 99 | BAC0146\|emmdR\|tr\|D5CJ69\|D5CJ69_ENTCC |
| 15123_chromosome | emrA | *Phytobacter diazotrophicus* | Pd-PT1 | | MONEIB_03684 | BAC0147\|emrA\|sp\|P27303\|EMRA_ECOLI | 83.077 | 390 | 66 | 0 | 1 | 390 | 1 | 390 | 0 | 659 | 100 | BAC0147\|emrA\|sp\|P27303\|EMRA_ECOLI |
| 15123_chromosome | emrB | *Phytobacter diazotrophicus* | Pd-PT1 | | MONEIB_03685 | BAC0148\|emrB\|sp\|P0AEJ0\|EMRB_ECOLI | 94.024 | 502 | 30 | 0 | 1 | 502 | 1 | 502 | 0 | 939 | 98 | BAC0148\|emrB\|sp\|P0AEJ0\|EMRB_ECOLI |
| 15123_chromosome | emrD | *Phytobacter diazotrophicus* | Pd-PT1 | | MONEIB_03050 | BAC0149\|emrD\|sp\|P31442\|EMRD_ECOLI | 82.308 | 390 | 69 | 0 | 1 | 390 | 1 | 390 | 0 | 566 | 94 | BAC0149\|emrD\|sp\|P31442\|EMRD_ECOLI |
| 15123_chromosome | emrR | *Phytobacter diazotrophicus* | Pd-PT1 | | MONEIB_03683 | BAC0559\|emrR\|sp\|P0ACR9\|MPRA_ECOLI | 91.429 | 175 | 15 | 0 | 1 | 175 | 1 | 175 | 1,52E-105 | 335 | 99 | BAC0559\|emrR\|sp\|P0ACR9\|MPRA_ECOLI |
| 15123_chromosome | fabI | *Phytobacter diazotrophicus* | Pd-PT1 | | MONEIB_01631 | BAC0156\|fabI\|sp\|P0AEK4\|FABI_ECOLI | 93.893 | 262 | 16 | 0 | 1 | 262 | 1 | 262 | 0 | 510 | 100 | BAC0156\|fabI\|sp\|P0AEK4\|FABI_ECOLI |
| 15123_chromosome | fieF/yiip | *Phytobacter diazotrophicus* | Pd-PT1 | | MONEIB_04093 | BAC0167\|fieF/yiip\|sp\|P69380\|FIEF_ECOLI | 88.356 | 292 | 34 | 0 | 1 | 292 | 1 | 292 | 0 | 516 | 99 | BAC0167\|fieF/yiip\|sp\|P69380\|FIEF_ECOLI |
| 15123_chromosome | glpF | *Phytobacter diazotrophicus* | Pd-PT1 | | MONEIB_04080 | BAC0181\|glpF\|sp\|P0AER0\|GLPF_ECOLI | 89.362 | 282 | 29 | 1 | 1 | 282 | 1 | 281 | 0 | 515 | 100 | BAC0181\|glpF\|sp\|P0AER0\|GLPF_ECOLI |
| 15123_chromosome | ibpA | *Phytobacter diazotrophicus* | Pd-PT1 | | MONEIB_03040 | BAC0194\|ibpA\|sp\|P0C054\|IBPA_ECOLI | 94.161 | 137 | 8 | 0 | 1 | 137 | 1 | 137 | 9,34E-80 | 265 | 100 | BAC0194\|ibpA\|sp\|P0C054\|IBPA_ECOLI |
| 15123_chromosome | ibpB | *Phytobacter diazotrophicus* | Pd-PT1 | | MONEIB_03041 | BAC0195\|ibpB\|sp\|P0C058\|IBPB_ECOLI | 80.986 | 142 | 27 | 0 | 1 | 142 | 1 | 142 | 2,54E-70 | 244 | 100 | BAC0195\|ibpB\|sp\|P0C058\|IBPB_ECOLI |
| 15123_chromosome | iclR | *Phytobacter diazotrophicus* | Pd-PT1 | | MONEIB_04941 | BAC0196\|iclR\|sp\|P16528\|ICLR_ECOLI | 87.591 | 274 | 34 | 0 | 1 | 274 | 1 | 274 | 0 | 497 | 99 | BAC0196\|iclR\|sp\|P16528\|ICLR_ECOLI |
| 15123_chromosome | kexD | *Phytobacter diazotrophicus* | Pd-PT1 | | MONEIB_01313 | BAC0492\|kexD\|tr\|A6TA71\|A6TA71_KLEP7 | 85.921 | 1037 | 146 | 0 | 1 | 1037 | 1 | 1037 | 0 | 1835 | 99 | BAC0492\|kexD\|tr\|A6TA71\|A6TA71_KLEP7 |
| 15123_chromosome | kpnE | *Phytobacter diazotrophicus* | Pd-PT1 | | MONEIB_02799 | BAC0476\|kpnE\|tr\|C4X7Z3\|C4X7Z3_KLEPN | 81.667 | 120 | 22 | 0 | 1 | 120 | 1 | 120 | 1.63e-65 | 189 | 100 | BAC0476\|kpnE\|tr\|C4X7Z3\|C4X7Z3_KLEPN |
| 15123_chromosome | kpnF | *Phytobacter diazotrophicus* | Pd-PT1 | | MONEIB_02798 | BAC0477\|kpnF\|tr\|C4X7Z4\|C4X7Z4_KLEPN | 83.486 | 109 | 18 | 0 | 1 | 109 | 1 | 109 | 6.4e-63 | 182 | 100 | BAC0477\|kpnF\|tr\|C4X7Z4\|C4X7Z4_KLEPN |
| 15123_chromosome | kpnO | *Phytobacter diazotrophicus* | Pd-PT1 | | MONEIB_03535 | BAC0529\|kpnO\|tr\|C4XBC3\|C4XBC3_KLEPN | 82.4 | 375 | 54 | 3 | 1 | 373 | 1 | 365 | 0 | 606 | 100 | BAC0529\|kpnO\|tr\|C4XBC3\|C4XBC3_KLEPN |
| 15123_chromosome | marA | *Phytobacter diazotrophicus* | Pd-PT1 | | MONEIB_01477 | BAC0560\|marA\|sp\|P0ACH5\|MARA_ECOLI | 92.126 | 127 | 10 | 0 | 1 | 127 | 1 | 127 | 2,63E-71 | 245 | 100 | BAC0560\|marA\|sp\|P0ACH5\|MARA_ECOLI |
| 15123_chromosome | marR | *Phytobacter diazotrophicus* | Pd-PT1 | | MONEIB_01478 | BAC0561\|marR\|sp\|P27245\|MARR_ECOLI | 86.806 | 144 | 19 | 0 | 11 | 154 | 1 | 144 | 8.17e-94 | 263 | 94 | BAC0561\|marR\|sp\|P27245\|MARR_ECOLI |
| 15123_chromosome | mdfA/cmr | *Phytobacter diazotrophicus* | Pd-PT1 | | MONEIB_01345 | BAC0208\|mdfA/cmr\|sp\|P0AEY8\|MDFA_ECO | 87.286 | 409 | 52 | 0 | 1 | 409 | 1 | 409 | 0 | 716 | 99 | BAC0208\|mdfA/cmr\|sp\|P0AEY8\|MDFA_ECOL |
| 15123_chromosome | mdtB/yegN | *Phytobacter diazotrophicus* | Pd-PT1 | | MONEIB_04522 | BAC0211\|mdtB/yegN\|sp\|P76398\|MDTB_ECO | 90.192 | 1040 | 102 | 0 | 1 | 1040 | 1 | 1040 | 0 | 1837 | 100 | BAC0211\|mdtB/yegN\|sp\|P76398\|MDTB_ECOL |
| 15123_chromosome | mdtC/yegO | *Phytobacter diazotrophicus* | Pd-PT1 | | MONEIB_04521 | BAC0212\|mdtC/yegO\|sp\|P76399\|MDTC_ECO | 89.561 | 1025 | 107 | 0 | 1 | 1025 | 1 | 1025 | 0 | 1819 | 100 | BAC0212\|mdtC/yegO\|sp\|P76399\|MDTC_ECO |
| 15123_chromosome | mdtG/yceE | *Phytobacter diazotrophicus* | Pd-PT1 | | MONEIB_02041 | BAC0215\|mdtG/yceE\|sp\|P25744\|MDTG_ECO | 83.168 | 404 | 68 | 0 | 2 | 405 | 5 | 408 | 0 | 660 | 99 | BAC0215\|mdtG/yceE\|sp\|P25744\|MDTG_ECO |
| 15123_chromosome | mdtK/ydhE | *Phytobacter diazotrophicus* | Pd-PT1 | | MONEIB_01211 | BAC0218\|mdtK/ydhE\|sp\|P37340\|MDTK_ECO | 89.278 | 457 | 49 | 0 | 1 | 457 | 1 | 457 | 0 | 814 | 100 | BAC0218\|mdtK/ydhE\|sp\|P37340\|MDTK_ECOL |
| 15123_chromosome | mgtA | *Phytobacter diazotrophicus* | Pd-PT1 | | MONEIB_04954 | BAC0087\|mgtA\|sp\|P0ABB8\|ATMA_ECOLI | 85.128 | 901 | 131 | 1 | 1 | 901 | 1 | 898 | 0 | 1600 | 100 | BAC0087\|mgtA\|sp\|P0ABB8\|ATMA_ECOLI |
| 15123_chromosome | mntH/yfeP | *Phytobacter diazotrophicus* | Pd-PT1 | | MONEIB_00199 | BAC0251\|mntH/yfeP\|sp\|P0A769\|MNTH_ECO | 90.291 | 412 | 40 | 0 | 1 | 412 | 1 | 412 | 0 | 731 | 100 | BAC0251\|mntH/yfeP\|sp\|P0A769\|MNTH_ECOL |
| 15123_chromosome | mntP/yebN | *Phytobacter diazotrophicus* | Pd-PT1 | | MONEIB_02700 | BAC0252\|mntP/yebN\|sp\|P76264\|MNTP_ECO | 82.796 | 186 | 32 | 0 | 1 | 186 | 1 | 186 | 2.72e-113 | 316 | 99 | BAC0252\|mntP/yebN\|sp\|P76264\|MNTP_ECO |
| 15123_chromosome | mntR | *Phytobacter diazotrophicus* | Pd-PT1 | | MONEIB_02333 | BAC0253\|mntR\|sp\|P0A9F1\|MNTR_ECOLI | 89.542 | 153 | 15 | 1 | 1 | 152 | 1 | 153 | 6,73E-81 | 269 | 97 | BAC0253\|mntR\|sp\|P0A9F1\|MNTR_ECOLI |
| 15123_chromosome | modA | *Phytobacter diazotrophicus* | Pd-PT1 | | MONEIB_02391 | BAC0609\|modA\|sp\|P37329\|MODA_ECOLI | 83.529 | 255 | 42 | 0 | 1 | 255 | 1 | 255 | 6.3e-160 | 439 | 99 | BAC0609\|modA\|sp\|P37329\|MODA_ECOLI |
| 15123_chromosome | modB | *Phytobacter diazotrophicus* | Pd-PT1 | | MONEIB_02390 | BAC0610\|modB\|sp\|P0AF01\|MODB_ECOLI | 91.703 | 229 | 19 | 0 | 1 | 229 | 1 | 229 | 1.23e-140 | 388 | 100 | BAC0610\|modB\|sp\|P0AF01\|MODB_ECOLI |
| 15123_chromosome | modC | *Phytobacter diazotrophicus* | Pd-PT1 | | MONEIB_02389 | BAC0611\|modC\|sp\|P09833\|MODC_ECOLI | 85.795 | 352 | 50 | 0 | 1 | 352 | 1 | 352 | 0 | 583 | 100 | BAC0611\|modC\|sp\|P09833\|MODC_ECOLI |
| 15123_chromosome | modE | *Phytobacter diazotrophicus* | Pd-PT1 | | MONEIB_02394 | BAC0608\|modE\|sp\|P0A9G8\|MODE_ECOLI | 82.061 | 262 | 47 | 0 | 1 | 262 | 1 | 262 | 1.69e-141 | 393 | 100 | BAC0608\|modE\|sp\|P0A9G8\|MODE_ECOLI |
| 15123_chromosome | nfsA | *Phytobacter diazotrophicus* | Pd-PT1 | | MONEIB_01361 | BAC0540\|nfsA\|sp\|P17117\|NFSA_ECOLI | 81.667 | 240 | 44 | 0 | 1 | 240 | 1 | 240 | 3,13E-128 | 398 | 100 | BAC0540\|nfsA\|sp\|P17117\|NFSA_ECOLI |
| 15123_chromosome | nikA | *Phytobacter diazotrophicus* | Pd-PT1 | | MONEIB_04207 | BAC0270\|nikA\|sp\|P33590\|NIKA_ECOLI | 80.88 | 523 | 100 | 0 | 1 | 523 | 2 | 524 | 0 | 899 | 100 | BAC0270\|nikA\|sp\|P33590\|NIKA_ECOLI |
| 15123_chromosome | nikB | *Phytobacter diazotrophicus* | Pd-PT1 | | MONEIB_04206 | BAC0271\|nikB\|sp\|P33591\|NIKB_ECOLI | 84.076 | 314 | 50 | 0 | 1 | 314 | 1 | 314 | 0 | 548 | 100 | BAC0271\|nikB\|sp\|P33591\|NIKB_ECOLI |
| 15123_chromosome | nikC | *Phytobacter diazotrophicus* | Pd-PT1 | | MONEIB_04205 | BAC0272\|nikC\|sp\|P0AFA9\|NIKC_ECOLI | 84.477 | 277 | 43 | 0 | 1 | 277 | 1 | 277 | 5.59e-163 | 449 | 100 | BAC0272\|nikC\|sp\|P0AFA9\|NIKC_ECOLI |
| 15123_chromosome | nikR | *Phytobacter diazotrophicus* | Pd-PT1 | | MONEIB_04202 | BAC0275\|nikR\|sp\|P0A6Z6\|NIKR_ECOLI | 81.818 | 132 | 24 | 0 | 1 | 132 | 1 | 132 | 2.55e-68 | 198 | 89 | BAC0275\|nikR\|sp\|P0A6Z6\|NIKR_ECOLI |
| 15123_chromosome | oqxA | *Phytobacter diazotrophicus* | Pd-PT1 | | MONEIB_03988 | BAC0294\|oqxA\|tr\|Q69HW3\|Q69HW3_ECOL | 90.537 | 391 | 37 | 0 | 1 | 391 | 1 | 391 | 0 | 684 | 100 | BAC0294\|oqxA\|tr\|Q69HW3\|Q69HW3_ECOLX |
| 15123_chromosome | oqxB | *Phytobacter diazotrophicus* | Pd-PT1 | | MONEIB_03987 | BAC0295\|oqxB\|tr\|Q69HW2\|Q69HW2_ECOL | 96.952 | 1050 | 32 | 0 | 1 | 1050 | 1 | 1050 | 0 | 2056 | 100 | BAC0295\|oqxB\|tr\|Q69HW2\|Q69HW2_ECOLX |
| 15123_chromosome | ostA/lptD | *Phytobacter diazotrophicus* | Pd-PT1 | | MONEIB_05363 | BAC0296\|ostA/lptD\|sp\|P31554\|LPTD_ECOLI | 82.398 | 784 | 134 | 3 | 9 | 788 | 1 | 784 | 0 | 1366 | 99 | BAC0296\|ostA/lptD\|sp\|P31554\|LPTD_ECOLI |
| 15123_chromosome | oxyRkp | *Phytobacter diazotrophicus* | Pd-PT1 | | MONEIB_04043 | BAC0536\|oxyRkp\|tr\|C4WZN6\|C4WZN6_KLE | 97.705 | 305 | 7 | 0 | 1 | 305 | 1 | 305 | 0 | 611 | 100 | BAC0536\|oxyRkp\|tr\|C4WZN6\|C4WZN6_KLEP |
| 15123_chromosome | pcoA | *Phytobacter diazotrophicus* | Pd-PT1 | | MONEIB_00640 | BAC0303\|pcoA\|sp\|Q47452\|PCOA_ECOLX | 100 | 605 | 0 | 0 | 1 | 605 | 1 | 605 | 0 | 1255 | 100 | BAC0303\|pcoA\|sp\|Q47452\|PCOA_ECOLX |
| 15123_chromosome | pcoB | *Phytobacter diazotrophicus* | Pd-PT1 | | MONEIB_00641 | BAC0304\|pcoB\|sp\|Q47453\|PCOB_ECOLX | 100 | 296 | 0 | 0 | 3 | 298 | 1 | 296 | 0 | 609 | 99 | BAC0304\|pcoB\|sp\|Q47453\|PCOB_ECOLX |
| 15123_chromosome | pcoC | *Phytobacter diazotrophicus* | Pd-PT1 | | MONEIB_00642 | BAC0305\|pcoC\|sp\|Q47454\|PCOC_ECOLX | 100 | 126 | 0 | 0 | 1 | 126 | 1 | 126 | 1,04E-75 | 256 | 100 | BAC0305\|pcoC\|sp\|Q47454\|PCOC_ECOLX |
| 15123_chromosome | pcoD | *Phytobacter diazotrophicus* | Pd-PT1 | | MONEIB_00643 | BAC0306\|pcoD\|sp\|Q47455\|PCOD_ECOLX | 99.676 | 309 | 1 | 0 | 1 | 309 | 1 | 309 | 0 | 611 | 100 | BAC0306\|pcoD\|sp\|Q47455\|PCOD_ECOLX |
| 15123_chromosome | pcoE | *Phytobacter diazotrophicus* | Pd-PT1 | | MONEIB_00646 | BAC0307\|pcoE\|sp\|Q47459\|PCOE_ECOLX | 90.972 | 144 | 13 | 0 | 1 | 144 | 1 | 144 | 1.94e-83 | 237 | 100 | BAC0307\|pcoE\|sp\|Q47459\|PCOE_ECOLX |
| 15123_chromosome | pcoR | *Phytobacter diazotrophicus* | Pd-PT1 | | MONEIB_00644 | BAC0308\|pcoR\|sp\|Q47456\|PCOR_ECOLX | 99.558 | 226 | 1 | 0 | 1 | 226 | 1 | 226 | 4.31e-167 | 455 | 100 | BAC0308\|pcoR\|sp\|Q47456\|PCOR_ECOLX |
| 15123_chromosome | pcoS | *Phytobacter diazotrophicus* | Pd-PT1 | | MONEIB_00645 | BAC0309\|pcoS\|sp\|Q47457\|PCOS_ECOLX | 98.712 | 466 | 6 | 0 | 1 | 466 | 1 | 466 | 0 | 945 | 100 | BAC0309\|pcoS\|sp\|Q47457\|PCOS_ECOLX |
| 15123_chromosome | phoB | *Phytobacter diazotrophicus* | Pd-PT1 | | MONEIB_01960 | BAC0530\|phoB\|tr\|C4X6T6\|C4X6T6_KLEPN | 90.991 | 222 | 20 | 0 | 1 | 222 | 15 | 236 | 3,26E-136 | 417 | 99 | BAC0530\|phoB\|tr\|C4X6T6\|C4X6T6_KLEPN |
| 15123_chromosome | phoR | *Phytobacter diazotrophicus* | Pd-PT1 | | MONEIB_01961 | BAC0531\|phoR\|tr\|C4X6T5\|C4X6T5_KLEPN | 81.59 | 478 | 87 | 1 | 1 | 477 | 5 | 482 | 0 | 827 | 99 | BAC0531\|phoR\|tr\|C4X6T5\|C4X6T5_KLEPN |
| 15123_chromosome | pitA | *Phytobacter diazotrophicus* | Pd-PT1 | | MONEIB_00296 | BAC0312\|pitA\|sp\|P0AFJ7\|PITA_ECOLI | 85.972 | 499 | 69 | 1 | 1 | 498 | 1 | 499 | 0 | 844 | 100 | BAC0312\|pitA\|sp\|P0AFJ7\|PITA_ECOLI |
| 15123_chromosome | pstA | *Phytobacter diazotrophicus* | Pd-PT1 | | MONEIB_03010 | BAC0315\|pstA\|sp\|P07654\|PSTA_ECOLI | 91.525 | 295 | 25 | 0 | 1 | 295 | 1 | 295 | 0 | 544 | 100 | BAC0315\|pstA\|sp\|P07654\|PSTA_ECOLI |
| 15123_chromosome | pstB | *Phytobacter diazotrophicus* | Pd-PT1 | | MONEIB_03011 | BAC0316\|pstB\|sp\|P0AAH0\|PSTB_ECOLI | 97.276 | 257 | 7 | 0 | 1 | 257 | 1 | 257 | 0 | 526 | 100 | BAC0316\|pstB\|sp\|P0AAH0\|PSTB_ECOLI |
| 15123_chromosome | pstC | *Phytobacter diazotrophicus* | Pd-PT1 | | MONEIB_03009 | BAC0317\|pstC\|sp\|P0AGH8\|PSTC_ECOLI | 94.984 | 319 | 16 | 0 | 1 | 319 | 1 | 319 | 0 | 594 | 100 | BAC0317\|pstC\|sp\|P0AGH8\|PSTC_ECOLI |
| 15123_chromosome | pstS | *Phytobacter diazotrophicus* | Pd-PT1 | | MONEIB_03008 | BAC0318\|pstS\|sp\|P0AG82\|PSTS_ECOLI | 87.861 | 346 | 42 | 0 | 1 | 346 | 1 | 346 | 0 | 602 | 100 | BAC0318\|pstS\|sp\|P0AG82\|PSTS_ECOLI |
| 15123_chromosome | rcnR/yohL | *Phytobacter diazotrophicus* | Pd-PT1 | | MONEIB_03121 | BAC0332\|rcnR/yohL\|sp\|P64530\|RCNR_ECO | 87.778 | 90 | 11 | 0 | 1 | 90 | 1 | 90 | 2,23E-39 | 161 | 100 | BAC0332\|rcnR/yohL\|sp\|P64530\|RCNR_ECOL |
| 15123_chromosome | robA | *Phytobacter diazotrophicus* | Pd-PT1 | | MONEIB_05431 | BAC0334\|robA\|sp\|P0ACI0\|ROB_ECOLI | 81.315 | 289 | 54 | 0 | 1 | 289 | 1 | 289 | 2,26E-164 | 494 | 100 | BAC0334\|robA\|sp\|P0ACI0\|ROB_ECOLI |
| 15123_chromosome | rpoS | *Phytobacter diazotrophicus* | Pd-PT1 | | MONEIB_02131 | BAC0335\|rpoS\|sp\|P35540\|RPOS_SHIFL | 98.788 | 330 | 4 | 0 | 1 | 330 | 1 | 330 | 0 | 652 | 100 | BAC0335\|rpoS\|sp\|P35540\|RPOS_SHIFL |
| 15123_chromosome | silA | *Phytobacter diazotrophicus* | Pd-PT1 | | MONEIB_00633 | BAC0341\|silA\|sp\|Q9ZHC9\|SILA_SALTM | 99.332 | 1048 | 7 | 0 | 1 | 1048 | 1 | 1048 | 0 | 2106 | 100 | BAC0341\|silA\|sp\|Q9ZHC9\|SILA_SALTM |
| 15123_chromosome | silB | *Phytobacter diazotrophicus* | Pd-PT1 | | MONEIB_00632 | BAC0342\|silB\|sp\|Q9ZHD0\|SILB_SALTM | 96.279 | 430 | 16 | 0 | 1 | 430 | 1 | 430 | 0 | 858 | 100 | BAC0342\|silB\|sp\|Q9ZHD0\|SILB_SALTM |
| 15123_chromosome | silC | *Phytobacter diazotrophicus* | Pd-PT1 | | MONEIB_00630 | BAC0343\|silC\|sp\|Q9ZHD2\|SILC_SALTM | 96.746 | 461 | 15 | 0 | 1 | 461 | 1 | 461 | 0 | 908 | 100 | BAC0343\|silC\|sp\|Q9ZHD2\|SILC_SALTM |
| 15123_chromosome | silE | *Phytobacter diazotrophicus* | Pd-PT1 | | MONEIB_00627 | BAC0344\|silE\|sp\|Q9Z4N3\|SILE_SALTM | 80.42 | 143 | 28 | 0 | 1 | 143 | 1 | 143 | 1.19e-84 | 239 | 100 | BAC0344\|silE\|sp\|Q9Z4N3\|SILE_SALTM |
| 15123_chromosome | silF | *Phytobacter diazotrophicus* | Pd-PT1 | | MONEIB_00631 | tr\|R4WBT7\|R4WBT7_KLEPN | 97.436 | 117 | 3 | 0 | 1 | 117 | 1 | 117 | 1.37e-82 | 232 | 100 | tr\|R4WBT7\|R4WBT7_KLEPN |
| 15123_chromosome | silP | *Phytobacter diazotrophicus* | Pd-PT1 | | MONEIB_00635 | BAC0346\|silP\|sp\|Q9ZHC7\|SILP_SALTM | 98.157 | 814 | 14 | 1 | 1 | 813 | 11 | 824 | 0 | 1625 | 100 | BAC0346\|silP\|sp\|Q9ZHC7\|SILP_SALTM |

| | | | | | | | | | | | | | | | | | | |
|---|---|---|---|---|---|---|---|---|---|---|---|---|---|---|---|---|---|---|
| 15123_chromosome | silR | *Phytobacter diazotrophicus* | Pd-PT1 | | MONEIB_00629 | BAC0347\|silR\|sp\|Q9ZHD3\|SILR_SALTM | 92.982 | 228 | 14 | 2 | 1 | 226 | 1 | 228 | 1,07E-136 | 419 | 100 | BAC0347\|silR\|sp\|Q9ZHD3\|SILR_SALTM |
| 15123_chromosome | silS | *Phytobacter diazotrophicus* | Pd-PT1 | | MONEIB_00628 | BAC0348\|silS\|sp\|Q9ZHD4\|SILS_SALTM | 92.713 | 494 | 32 | 3 | 1 | 490 | 1 | 494 | 0 | 922 | 99 | BAC0348\|silS\|sp\|Q9ZHD4\|SILS_SALTM |
| 15123_chromosome | smdA | *Phytobacter diazotrophicus* | Pd-PT1 | | MONEIB_00866 | BAC0353\|smdA\|tr\|A7VN01\|A7VN01_SERMA | 81.261 | 587 | 110 | 0 | 1 | 587 | 1 | 587 | 0 | 951 | 100 | BAC0353\|smdA\|tr\|A7VN01\|A7VN01_SERMA |
| 15123_chromosome | sodA | *Phytobacter diazotrophicus* | Pd-PT1 | | MONEIB_04100 | BAC0368\|sodA\|sp\|P00448\|SODM_ECOLI | 97.087 | 206 | 6 | 0 | 1 | 206 | 1 | 206 | 1,32E-136 | 417 | 100 | BAC0368\|sodA\|sp\|P00448\|SODM_ECOLI |
| 15123_chromosome | sodB | *Phytobacter diazotrophicus* | Pd-PT1 | | MONEIB_01222 | BAC0707\|sodB\|sp\|P0AGD3\|SODF_ECOLI | 90.674 | 193 | 18 | 0 | 1 | 193 | 1 | 193 | 2,05E-117 | 367 | 100 | BAC0707\|sodB\|sp\|P0AGD3\|SODF_ECOLI |
| 15123_chromosome | soxR | *Phytobacter diazotrophicus* | Pd-PT1 | | MONEIB_04879 | BAC0370\|soxR\|sp\|P0ACS2\|SOXR_ECOLI | 88.816 | 152 | 17 | 0 | 1 | 152 | 1 | 152 | 7,89E-86 | 281 | 100 | BAC0370\|soxR\|sp\|P0ACS2\|SOXR_ECOLI |
| 15123_chromosome | soxS | *Phytobacter diazotrophicus* | Pd-PT1 | | MONEIB_04880 | BAC0371\|soxS\|sp\|P0A9E2\|SOXS_ECOLI | 90.476 | 105 | 10 | 0 | 1 | 105 | 1 | 105 | 3.8e-69 | 197 | 98 | BAC0371\|soxS\|sp\|P0A9E2\|SOXS_ECOLI |
| 15123_chromosome | sugE | *Phytobacter diazotrophicus* | Pd-PT1 | | MONEIB_04025 | BAC0378\|sugE\|sp\|P69937\|SUGE_ECOLI | 87.5 | 104 | 13 | 0 | 1 | 104 | 1 | 104 | 3.32e-59 | 172 | 99 | BAC0378\|sugE\|sp\|P69937\|SUGE_ECOLI |
| 15123_chromosome | tolC | *Phytobacter diazotrophicus* | Pd-PT1 | | MONEIB_04391 | BAC0393\|tolC\|sp\|P02930\|TOLC_ECOLI | 86.57 | 484 | 61 | 2 | 1 | 480 | 1 | 484 | 0 | 825 | 99 | BAC0393\|tolC\|sp\|P02930\|TOLC_ECOLI |
| 15123_chromosome | ychH | *Phytobacter diazotrophicus* | Pd-PT1 | | MONEIB_03669 | BAC0434\|ychH\|sp\|P0AB49\|YCHH_ECOLI | 88.043 | 92 | 10 | 1 | 1 | 91 | 1 | 92 | 9,57E-32 | 140 | 100 | BAC0434\|ychH\|sp\|P0AB49\|YCHH_ECOLI |
| 15123_chromosome | yieF | *Phytobacter diazotrophicus* | Pd-PT1 | | MONEIB_03018 | BAC0541\|yieF\|sp\|P0AGE6\|YIEF_ECOLI | 86.631 | 187 | 25 | 0 | 1 | 187 | 1 | 187 | 2.32e-122 | 338 | 99 | BAC0541\|yieF\|sp\|P0AGE6\|YIEF_ECOLI |
| 15123_chromosome | zntR/yhdM | *Phytobacter diazotrophicus* | Pd-PT1 | | MONEIB_00240 | BAC0462\|zntR/yhdM\|sp\|P0ACS5\|ZNTR_EC | 86.861 | 137 | 18 | 0 | 1 | 137 | 1 | 137 | 9.85e-90 | 252 | 99 | BAC0462\|zntR/yhdM\|sp\|P0ACS5\|ZNTR_ECO |
| 15123_chromosome | znuB/yebI | *Phytobacter diazotrophicus* | Pd-PT1 | | MONEIB_02655 | BAC0464\|znuB/yebI\|sp\|P39832\|ZNUB_ECO | 93.103 | 261 | 18 | 0 | 1 | 261 | 1 | 261 | 2,35E-158 | 476 | 100 | BAC0464\|znuB/yebI\|sp\|P39832\|ZNUB_ECOL |
| 15123_chromosome | znuC/yebM | *Phytobacter diazotrophicus* | Pd-PT1 | | MONEIB_02656 | BAC0465\|znuC/yebM\|sp\|P0A9X1\|ZNUC_EC | 88 | 250 | 30 | 0 | 1 | 250 | 1 | 250 | 2,53E-148 | 450 | 99 | BAC0465\|znuC/yebM\|sp\|P0A9X1\|ZNUC_ECC |
| 15123_chromosome | zraR/hydH | *Phytobacter diazotrophicus* | Pd-PT1 | | MONEIB_00938 | BAC0467\|zraR/hydH\|sp\|P14375\|ZRAR_ECC | 83.296 | 443 | 72 | 1 | 1 | 443 | 1 | 441 | 0 | 745 | 100 | BAC0467\|zraR/hydH\|sp\|P14375\|ZRAR_ECOL |
| 15123_chromosome | zupT/ygiE | *Phytobacter diazotrophicus* | Pd-PT1 | | MONEIB_04387 | BAC0469\|zupT/ygiE\|sp\|P0A8H3\|ZUPT_ECO | 88.803 | 259 | 27 | 1 | 1 | 259 | 1 | 257 | 9,00E-142 | 431 | 100 | BAC0469\|zupT/ygiE\|sp\|P0A8H3\|ZUPT_ECOL |
| 15123_chromosome | zur/yjbK | *Phytobacter diazotrophicus* | Pd-PT1 | | MONEIB_04900 | BAC0470\|zur/yjbK\|sp\|P0AC51\|ZUR_ECOLI | 88.304 | 171 | 20 | 0 | 1 | 171 | 1 | 171 | 2.17e-114 | 317 | 100 | BAC0470\|zur/yjbK\|sp\|P0AC51\|ZUR_ECOLI |
| 15682_plasmid_0 | arsA | *Phytobacter ursingii* | Pu-PT2 | 2 | MJABPG_0171 | BAC0030\|arsA\|sp\|P52145\|ARSA2_ECOLX | 98.971 | 583 | 6 | 0 | 1 | 583 | 1 | 583 | 0 | 1177 | 100 | BAC0030\|arsA\|sp\|P52145\|ARSA2_ECOLX |
| 15682_plasmid_0 | arsB | *Phytobacter ursingii* | Pu-PT2 | 2 | MJABPG_0076 | BAC0576\|arsB\|sp\|P52146\|ARSB2_ECOLX | 98.995 | 199 | 2 | 0 | 1 | 199 | 231 | 429 | 3.78e-137 | 385 | 100 | BAC0576\|arsB\|sp\|P52146\|ARSB2_ECOLX |
| 15682_plasmid_0 | arsC | *Phytobacter ursingii* | Pu-PT2 | 2 | MJABPG_0075 | BAC0583\|arsC\|sp\|P52147\|ARSC2_ECOLX | 99.291 | 141 | 1 | 0 | 1 | 141 | 1 | 141 | 1.43e-102 | 285 | 100 | BAC0583\|arsC\|sp\|P52147\|ARSC2_ECOLX |
| 15682_plasmid_0 | arsD | *Phytobacter ursingii* | Pu-PT2 | 2 | MJABPG_0170 | BAC0587\|arsD\|sp\|P52148\|ARSD2_ECOLX | 98.333 | 120 | 2 | 0 | 1 | 120 | 1 | 120 | 1,76E-71 | 245 | 100 | BAC0587\|arsD\|sp\|P52148\|ARSD2_ECOLX |
| 15682_plasmid_0 | arsR | *Phytobacter ursingii* | Pu-PT2 | 2 | MJABPG_0169 | BAC0591\|arsR\|sp\|P52144\|ARSR2_ECOLX | 100 | 117 | 0 | 0 | 1 | 117 | 1 | 117 | 2.09e-84 | 237 | 100 | BAC0591\|arsR\|sp\|P52144\|ARSR2_ECOLX |
| 15682_plasmid_0 | chrA | *Phytobacter ursingii* | Pu-PT2 | 2 | MJABPG_0084 | tr\|A0ABN6LZT4\|A0ABN6LZT4_9ENTR | 100 | 459 | 0 | 0 | 1 | 459 | 1 | 459 | 0 | 901 | 100 | tr\|A0ABN6LZT4\|A0ABN6LZT4_9ENTR |
| 15682_plasmid_0 | chrB | *Phytobacter ursingii* | Pu-PT2 | 2 | MJABPG_0085 | tr\|A0ABN6LZX9\|A0ABN6LZX9_9ENTR | 100 | 325 | 0 | 0 | 1 | 325 | 1 | 325 | 0 | 665 | 100 | tr\|A0ABN6LZX9\|A0ABN6LZX9_9ENTR |
| 15682_plasmid_0 | merA | *Phytobacter ursingii* | Pu-PT2 | 2 | MJABPG_0066 | sp\|Q51772\|MERA_PSEFL | 99.635 | 548 | 2 | 0 | 1 | 548 | 1 | 548 | 0 | 1105 | 100 | sp\|Q51772\|MERA_PSEFL |
| 15682_plasmid_0 | merD | *Phytobacter ursingii* | Pu-PT2 | 2 | MJABPG_0067 | BAC0666\|merD\|tr\|O66018\|O66018_PSEST | 98.347 | 121 | 2 | 0 | 1 | 121 | 1 | 121 | 8.27e-83 | 233 | 100 | BAC0666\|merD\|tr\|O66018\|O66018_PSEST |
| 15682_plasmid_0 | merE | *Phytobacter ursingii* | Pu-PT2 | 2 | MJABPG_0068 | BAC0672\|merE\|tr\|Q79BE4\|Q79BE4_PSEST | 100 | 78 | 0 | 0 | 1 | 78 | 1 | 78 | 3,10E-38 | 157 | 100 | BAC0672\|merE\|tr\|Q79BE4\|Q79BE4_PSEST |
| 15682_plasmid_0 | merF | *Phytobacter ursingii* | Pu-PT2 | 2 | MJABPG_0065 | BAC0228\|merF\|tr\|Q2QCN0\|Q2QCN0_9PSE | 100 | 81 | 0 | 0 | 1 | 81 | 1 | 81 | 8,24E-40 | 159 | 100 | BAC0228\|merF\|tr\|Q2QCN0\|Q2QCN0_9PSED |
| 15682_plasmid_0 | merP | *Phytobacter ursingii* | Pu-PT2 | 2 | MJABPG_0064 | sp\|Q51770\|MERP_PSEFL | 100 | 91 | 0 | 0 | 1 | 91 | 1 | 91 | 4.01e-62 | 179 | 100 | sp\|Q51770\|MERP_PSEFL |
| 15682_plasmid_0 | merR2 | *Phytobacter ursingii* | Pu-PT2 | 2 | MJABPG_0062 | BAC0688\|merR2\|tr\|Q79B70\|Q79B70_PSEST | 94.444 | 144 | 8 | 0 | 1 | 144 | 1 | 144 | 1,18E-85 | 283 | 100 | BAC0688\|merR2\|tr\|Q79B70\|Q79B70_PSEST |
| 15682_plasmid_0 | merT | *Phytobacter ursingii* | Pu-PT2 | 2 | MJABPG_0063 | sp\|Q51769\|MERT_PSEFL | 99.138 | 116 | 1 | 0 | 1 | 116 | 1 | 116 | 4,95E-63 | 223 | 100 | sp\|Q51769\|MERT_PSEFL |
| 15682_plasmid_0 | ncrA | *Phytobacter ursingii* | Pu-PT2 | 2 | MJABPG_0089 | BAC0263\|ncrA\|tr\|Q06VT3\|Q06VT3_9BACT | 100 | 432 | 0 | 0 | 1 | 432 | 1 | 432 | 0 | 865 | 100 | BAC0263\|ncrA\|tr\|Q06VT3\|Q06VT3_9BACT |
| 15682_plasmid_0 | ncrB | *Phytobacter ursingii* | Pu-PT2 | 2 | MJABPG_0090 | BAC0264\|ncrB\|tr\|Q06VT2\|Q06VT2_9BACT | 100 | 89 | 0 | 0 | 1 | 89 | 1 | 89 | 1.15e-61 | 177 | 100 | BAC0264\|ncrB\|tr\|Q06VT2\|Q06VT2_9BACT |
| 15682_plasmid_0 | ncrC | *Phytobacter ursingii* | Pu-PT2 | 2 | MJABPG_0091 | BAC0265\|ncrC\|tr\|D5CKG5\|D5CKG5_ENTCC | 100 | 376 | 0 | 0 | 1 | 376 | 1 | 376 | 0 | 768 | 100 | BAC0265\|ncrC\|tr\|D5CKG5\|D5CKG5_ENTCC |
| 15682_plasmid_0 | ncrY | *Phytobacter ursingii* | Pu-PT2 | 2 | MJABPG_0092 | BAC0266\|ncrY\|tr\|Q06VT0\|Q06VT0_9BACT | 100 | 136 | 0 | 0 | 1 | 136 | 5 | 140 | 1,67E-85 | 282 | 100 | BAC0266\|ncrY\|tr\|Q06VT0\|Q06VT0_9BACT |
| 15682_plasmid_0 | pcoA | *Phytobacter ursingii* | Pu-PT2 | 2 | MJABPG_0111 | BAC0303\|pcoA\|sp\|Q47452\|PCOA_ECOLX | 100 | 605 | 0 | 0 | 1 | 605 | 1 | 605 | 0 | 1255 | 100 | BAC0303\|pcoA\|sp\|Q47452\|PCOA_ECOLX |
| 15682_plasmid_0 | pcoB | *Phytobacter ursingii* | Pu-PT2 | 2 | MJABPG_0110 | BAC0304\|pcoB\|sp\|Q47453\|PCOB_ECOLX | 99.662 | 296 | 1 | 0 | 3 | 298 | 1 | 296 | 0 | 608 | 99 | BAC0304\|pcoB\|sp\|Q47453\|PCOB_ECOLX |
| 15682_plasmid_0 | pcoC | *Phytobacter ursingii* | Pu-PT2 | 2 | MJABPG_0109 | BAC0305\|pcoC\|sp\|Q47454\|PCOC_ECOLX | 100 | 126 | 0 | 0 | 1 | 126 | 1 | 126 | 1,04E-75 | 256 | 100 | BAC0305\|pcoC\|sp\|Q47454\|PCOC_ECOLX |
| 15682_plasmid_0 | pcoD | *Phytobacter ursingii* | Pu-PT2 | 2 | MJABPG_0108 | BAC0306\|pcoD\|sp\|Q47455\|PCOD_ECOLX | 100 | 309 | 0 | 0 | 1 | 309 | 1 | 309 | 0 | 612 | 100 | BAC0306\|pcoD\|sp\|Q47455\|PCOD_ECOLX |
| 15682_plasmid_0 | pcoE | *Phytobacter ursingii* | Pu-PT2 | 2 | MJABPG_0105 | BAC0307\|pcoE\|sp\|Q47459\|PCOE_ECOLX | 90.972 | 144 | 13 | 0 | 1 | 144 | 1 | 144 | 1.94e-83 | 237 | 100 | BAC0307\|pcoE\|sp\|Q47459\|PCOE_ECOLX |
| 15682_plasmid_0 | pcoR | *Phytobacter ursingii* | Pu-PT2 | 2 | MJABPG_0107 | BAC0308\|pcoR\|sp\|Q47456\|PCOR_ECOLX | 100 | 226 | 0 | 0 | 1 | 226 | 1 | 226 | 6,75E-153 | 457 | 100 | BAC0308\|pcoR\|sp\|Q47456\|PCOR_ECOLX |
| 15682_plasmid_0 | pcoS | *Phytobacter ursingii* | Pu-PT2 | 2 | MJABPG_0106 | BAC0309\|pcoS\|sp\|Q47457\|PCOS_ECOLX | 98.712 | 466 | 6 | 0 | 1 | 466 | 1 | 466 | 0 | 945 | 100 | BAC0309\|pcoS\|sp\|Q47457\|PCOS_ECOLX |
| 15682_plasmid_0 | silA | *Phytobacter ursingii* | Pu-PT2 | 2 | MJABPG_0118 | BAC0341\|silA\|sp\|Q9ZHC9\|SILA_SALTM | 99.141 | 1048 | 9 | 0 | 1 | 1048 | 1 | 1048 | 0 | 2103 | 100 | BAC0341\|silA\|sp\|Q9ZHC9\|SILA_SALTM |
| 15682_plasmid_0 | silB | *Phytobacter ursingii* | Pu-PT2 | 2 | MJABPG_0119 | BAC0342\|silB\|sp\|Q9ZHD0\|SILB_SALTM | 96.047 | 430 | 17 | 0 | 1 | 430 | 1 | 430 | 0 | 857 | 100 | BAC0342\|silB\|sp\|Q9ZHD0\|SILB_SALTM |
| 15682_plasmid_0 | silC | *Phytobacter ursingii* | Pu-PT2 | 2 | MJABPG_0121 | BAC0343\|silC\|sp\|Q9ZHD2\|SILC_SALTM | 96.529 | 461 | 16 | 0 | 1 | 461 | 1 | 461 | 0 | 907 | 100 | BAC0343\|silC\|sp\|Q9ZHD2\|SILC_SALTM |
| 15682_plasmid_0 | silE | *Phytobacter ursingii* | Pu-PT2 | 2 | MJABPG_0124 | BAC0344\|silE\|sp\|Q9Z4N3\|SILE_SALTM | 85.315 | 143 | 21 | 0 | 1 | 143 | 1 | 143 | 1,68E-72 | 249 | 100 | BAC0344\|silE\|sp\|Q9Z4N3\|SILE_SALTM |
| 15682_plasmid_0 | silF | *Phytobacter ursingii* | Pu-PT2 | 2 | MJABPG_0120 | tr\|R4WBT7\|R4WBT7_KLEPN | 97.436 | 117 | 3 | 0 | 1 | 117 | 1 | 117 | 1.37e-82 | 232 | 100 | tr\|R4WBT7\|R4WBT7_KLEPN |
| 15682_plasmid_0 | silP | *Phytobacter ursingii* | Pu-PT2 | 2 | MJABPG_0116 | BAC0346\|silP\|sp\|Q9ZHC7\|SILP_SALTM | 97.052 | 814 | 23 | 1 | 1 | 813 | 11 | 824 | 0 | 1610 | 100 | BAC0346\|silP\|sp\|Q9ZHC7\|SILP_SALTM |
| 15682_plasmid_0 | silR | *Phytobacter ursingii* | Pu-PT2 | 2 | MJABPG_0122 | BAC0347\|silR\|sp\|Q9ZHD3\|SILR_SALTM | 92.982 | 228 | 14 | 2 | 1 | 226 | 1 | 228 | 1,07E-136 | 419 | 100 | BAC0347\|silR\|sp\|Q9ZHD3\|SILR_SALTM |
| 15682_plasmid_0 | silS | *Phytobacter ursingii* | Pu-PT2 | 2 | MJABPG_0123 | BAC0348\|silS\|sp\|Q9ZHD4\|SILS_SALTM | 92.915 | 494 | 31 | 3 | 1 | 490 | 1 | 494 | 0 | 923 | 99 | BAC0348\|silS\|sp\|Q9ZHD4\|SILS_SALTM |
| 15682_chromosome | acrA | *Phytobacter ursingii* | Pu-PT2 | | NEFBOC_00728 | BAC0005\|acrA\|sp\|P0AE06\|ACRA_ECOLI | 84.461 | 399 | 60 | 1 | 1 | 399 | 1 | 397 | 0 | 647 | 100 | BAC0005\|acrA\|sp\|P0AE06\|ACRA_ECOLI |
| 15682_chromosome | acrB | *Phytobacter ursingii* | Pu-PT2 | | NEFBOC_00729 | BAC0006\|acrB\|sp\|P31224\|ACRB_ECOLI | 89.514 | 1049 | 110 | 0 | 1 | 1049 | 1 | 1049 | 0 | 1915 | 100 | BAC0006\|acrB\|sp\|P31224\|ACRB_ECOLI |
| 15682_chromosome | acrD | *Phytobacter ursingii* | Pu-PT2 | | NEFBOC_02468 | BAC0563\|acrD\|tr\|Q8ZN77\|Q8ZN77_SALTY | 90.628 | 1035 | 97 | 0 | 1 | 1035 | 1 | 1035 | 0 | 1943 | 99 | BAC0563\|acrD\|tr\|Q8ZN77\|Q8ZN77_SALTY |
| 15682_chromosome | actP/yjcG | *Phytobacter ursingii* | Pu-PT2 | | NEFBOC_05206 | BAC0564\|actP/yjcG\|sp\|P32705\|ACTP_ECOL | 91.075 | 549 | 49 | 0 | 1 | 549 | 1 | 549 | 0 | 1011 | 100 | BAC0564\|actP/yjcG\|sp\|P32705\|ACTP_ECOLI |
| 15682_chromosome | arsA | *Phytobacter ursingii* | Pu-PT2 | | NEFBOC_00020 | BAC0571\|arsA\|sp\|O50593\|ARSA_ACIMA | 93.986 | 582 | 35 | 0 | 1 | 582 | 1 | 582 | 0 | 1121 | 99 | BAC0571\|arsA\|sp\|O50593\|ARSA_ACIMA |
| 15682_chromosome | arsB | *Phytobacter ursingii* | Pu-PT2 | | NEFBOC_01740 | BAC0578\|arsB\|tr\|O50594\|O50594_ACIMU | 87.383 | 428 | 54 | 0 | 1 | 428 | 1 | 428 | 0 | 726 | 99 | BAC0578\|arsB\|tr\|O50594\|O50594_ACIMU |
| 15682_chromosome | arsB | *Phytobacter ursingii* | Pu-PT2 | | NEFBOC_02744 | BAC0578\|arsB\|tr\|O50594\|O50594_ACIMU | 97.487 | 199 | 5 | 0 | 1 | 199 | 231 | 429 | 2.54e-135 | 381 | 100 | BAC0578\|arsB\|tr\|O50594\|O50594_ACIMU |
| 15682_chromosome | arsC | *Phytobacter ursingii* | Pu-PT2 | | NEFBOC_01739 | BAC0582\|arsC\|sp\|P08692\|ARSC1_ECOLX | 84.286 | 140 | 22 | 0 | 1 | 140 | 1 | 140 | 4,57E-73 | 251 | 99 | BAC0582\|arsC\|sp\|P08692\|ARSC1_ECOLX |
| 15682_chromosome | arsC | *Phytobacter ursingii* | Pu-PT2 | | NEFBOC_02743 | BAC0584\|arsC\|sp\|O50595\|ARSC_ACIMA | 95.035 | 141 | 7 | 0 | 1 | 141 | 1 | 141 | 5.36e-100 | 278 | 100 | BAC0584\|arsC\|sp\|O50595\|ARSC_ACIMA |
| 15682_chromosome | arsD | *Phytobacter ursingii* | Pu-PT2 | | NEFBOC_00021 | BAC0587\|arsD\|sp\|P52148\|ARSD2_ECOLX | 91.667 | 120 | 10 | 0 | 1 | 120 | 1 | 120 | 6.37e-83 | 233 | 100 | BAC0587\|arsD\|sp\|P52148\|ARSD2_ECOLX |
| 15682_chromosome | arsR | *Phytobacter ursingii* | Pu-PT2 | | NEFBOC_00022 | BAC0591\|arsR\|sp\|P52144\|ARSR2_ECOLX | 89.474 | 114 | 12 | 0 | 3 | 116 | 4 | 117 | 1,83E-57 | 209 | 98 | BAC0591\|arsR\|sp\|P52144\|ARSR2_ECOLX |
| 15682_chromosome | baeR | *Phytobacter ursingii* | Pu-PT2 | | NEFBOC_01124 | BAC0039\|baeR\|sp\|P69228\|BAER_ECOLI | 93.333 | 240 | 16 | 0 | 1 | 240 | 1 | 240 | 1,82E-151 | 457 | 100 | BAC0039\|baeR\|sp\|P69228\|BAER_ECOLI |
| 15682_chromosome | bcr | *Phytobacter ursingii* | Pu-PT2 | | NEFBOC_03796 | BAC0041\|bcr\|sp\|P28246\|BCR_ECOLI | 86.364 | 396 | 54 | 0 | 1 | 396 | 1 | 396 | 0 | 663 | 99 | BAC0041\|bcr\|sp\|P28246\|BCR_ECOLI |
| 15682_chromosome | bhsA/ycfR/com | *Phytobacter ursingii* | Pu-PT2 | | NEFBOC_03264 | BAC0049\|bhsA/ycfR/comC\|sp\|P0AB40\|BHSA | 81.176 | 85 | 16 | 0 | 1 | 85 | 1 | 85 | 8.06e-48 | 142 | 100 | BAC0049\|bhsA/ycfR/comC\|sp\|P0AB40\|BHSA_ |
| 15682_chromosome | copA | *Phytobacter ursingii* | Pu-PT2 | | NEFBOC_01971 | BAC0725\|copA\|sp\|Q59385\|COPA_ECOLI | 85.132 | 834 | 123 | 1 | 1 | 833 | 1 | 834 | 0 | 1400 | 100 | BAC0725\|copA\|sp\|Q59385\|COPA_ECOLI |
| 15682_chromosome | corA | *Phytobacter ursingii* | Pu-PT2 | | NEFBOC_00285 | BAC0641\|corA\|sp\|P0A2R8\|CORA_SALTY | 95.253 | 316 | 15 | 0 | 1 | 316 | 1 | 316 | 0 | 616 | 100 | BAC0641\|corA\|sp\|P0A2R8\|CORA_SALTY |
| 15682_chromosome | corC | *Phytobacter ursingii* | Pu-PT2 | | NEFBOC_02752 | BAC0088\|corC\|sp\|P0A2L3\|CORC_SALTY | 93.836 | 292 | 17 | 1 | 1 | 291 | 1 | 292 | 0 | 528 | 100 | BAC0088\|corC\|sp\|P0A2L3\|CORC_SALTY |
| 15682_chromosome | corD | *Phytobacter ursingii* | Pu-PT2 | | NEFBOC_04451 | BAC0644\|corD\|sp\|Q56017\|APAG_SALTY | 85.6 | 125 | 18 | 0 | 1 | 125 | 1 | 125 | 1,25E-61 | 221 | 100 | BAC0644\|corD\|sp\|Q56017\|APAG_SALTY |
| 15682_chromosome | cpxA | *Phytobacter ursingii* | Pu-PT2 | | NEFBOC_01394 | BAC0532\|cpxA\|tr\|C4WZK5\|C4WZK5_KLEPN | 94.311 | 457 | 26 | 0 | 1 | 457 | 1 | 457 | 0 | 819 | 100 | BAC0532\|cpxA\|tr\|C4WZK5\|C4WZK5_KLEPN |
| 15682_chromosome | cpxR | *Phytobacter ursingii* | Pu-PT2 | | NEFBOC_01395 | BAC0533\|cpxR\|tr\|C4WZK6\|C4WZK6_KLEPN | 96.121 | 232 | 9 | 0 | 1 | 232 | 1 | 232 | 4.62e-155 | 425 | 100 | BAC0533\|cpxR\|tr\|C4WZK6\|C4WZK6_KLEPN |
| 15682_chromosome | cueR/ybbI | *Phytobacter ursingii* | Pu-PT2 | | NEFBOC_01970 | BAC0105\|cueR/ybbI\|sp\|P0A9G4\|CUER_ECC | 85.075 | 134 | 20 | 0 | 1 | 134 | 1 | 134 | 9,91E-72 | 244 | 96 | BAC0105\|cueR/ybbI\|sp\|P0A9G4\|CUER_ECO |
| 15682_chromosome | cutE/lnt | *Phytobacter ursingii* | Pu-PT2 | | NEFBOC_02753 | BAC0115\|cutE/lnt\|sp\|P23930\|LNT_ECOLI | 83.953 | 511 | 82 | 0 | 1 | 511 | 1 | 511 | 0 | 887 | 99 | BAC0115\|cutE/lnt\|sp\|P23930\|LNT_ECOLI |
| 15682_chromosome | dsbA | *Phytobacter ursingii* | Pu-PT2 | | NEFBOC_01324 | BAC0136\|dsbA\|sp\|P0AEG4\|DSBA_ECOLI | 81.25 | 208 | 38 | 1 | 1 | 207 | 1 | 208 | 5.04e-131 | 362 | 100 | BAC0136\|dsbA\|sp\|P0AEG4\|DSBA_ECOLI |
| 15682_chromosome | dsbB | *Phytobacter ursingii* | Pu-PT2 | | NEFBOC_04337 | BAC0137\|dsbB\|sp\|P0A6M2\|DSBB_ECOLI | 81.818 | 176 | 32 | 0 | 1 | 176 | 1 | 176 | 2.84e-111 | 310 | 100 | BAC0137\|dsbB\|sp\|P0A6M2\|DSBB_ECOLI |
| 15682_chromosome | dsbC | *Phytobacter ursingii* | Pu-PT2 | | NEFBOC_04119 | BAC0138\|dsbC\|sp\|P0AEG6\|DSBC_ECOLI | 81.435 | 237 | 43 | 1 | 1 | 237 | 1 | 236 | 4.6e-150 | 413 | 100 | BAC0138\|dsbC\|sp\|P0AEG6\|DSBC_ECOLI |
| 15682_chromosome | emmdR | *Phytobacter ursingii* | Pu-PT2 | | NEFBOC_05277 | BAC0146\|emmdR\|tr\|D5CJ69\|D5CJ69_ENTC | 89.542 | 459 | 48 | 0 | 1 | 459 | 1 | 459 | 0 | 825 | 99 | BAC0146\|emmdR\|tr\|D5CJ69\|D5CJ69_ENTCC |
| 15682_chromosome | emrA | *Phytobacter ursingii* | Pu-PT2 | | NEFBOC_02678 | BAC0147\|emrA\|sp\|P27303\|EMRA_ECOLI | 83.077 | 390 | 66 | 0 | 1 | 390 | 1 | 390 | 0 | 660 | 100 | BAC0147\|emrA\|sp\|P27303\|EMRA_ECOLI |
| 15682_chromosome | emrB | *Phytobacter ursingii* | Pu-PT2 | | NEFBOC_02679 | BAC0148\|emrB\|sp\|P0AEJ0\|EMRB_ECOLI | 93.625 | 502 | 32 | 0 | 1 | 502 | 1 | 502 | 0 | 938 | 98 | BAC0148\|emrB\|sp\|P0AEJ0\|EMRB_ECOLI |
| 15682_chromosome | emrD | *Phytobacter ursingii* | Pu-PT2 | | NEFBOC_04212 | BAC0149\|emrD\|sp\|P31442\|EMRD_ECOLI | 82.741 | 394 | 67 | 1 | 1 | 394 | 1 | 393 | 0 | 570 | 95 | BAC0149\|emrD\|sp\|P31442\|EMRD_ECOLI |
| 15682_chromosome | emrR | *Phytobacter ursingii* | Pu-PT2 | | NEFBOC_02677 | BAC0559\|emrR\|sp\|P0ACR9\|MPRA_ECOLI | 90.857 | 175 | 16 | 0 | 1 | 175 | 1 | 175 | 4.55e-121 | 334 | 99 | BAC0559\|emrR\|sp\|P0ACR9\|MPRA_ECOLI |
| 15682_chromosome | fabI | *Phytobacter ursingii* | Pu-PT2 | | NEFBOC_01860 | BAC0156\|fabI\|sp\|P0AEK4\|FABI_ECOLI | 93.893 | 262 | 16 | 0 | 1 | 262 | 1 | 262 | 0 | 510 | 100 | BAC0156\|fabI\|sp\|P0AEK4\|FABI_ECOLI |
| 15682_chromosome | fieF/yiip | *Phytobacter ursingii* | Pu-PT2 | | NEFBOC_01397 | BAC0167\|fieF/yiip\|sp\|P69380\|FIEF_ECOLI | 87.671 | 292 | 36 | 0 | 1 | 292 | 1 | 292 | 0 | 516 | 99 | BAC0167\|fieF/yiip\|sp\|P69380\|FIEF_ECOLI |
| 15682_chromosome | glpF | *Phytobacter ursingii* | Pu-PT2 | | NEFBOC_00940 | BAC0181\|glpF\|sp\|P0AER0\|GLPF_ECOLI | 92.308 | 78 | 6 | 0 | 1 | 78 | 1 | 78 | 2.81e-47 | 147 | 94 | BAC0181\|glpF\|sp\|P0AER0\|GLPF_ECOLI |
| 15682_chromosome | glpF | *Phytobacter ursingii* | Pu-PT2 | | NEFBOC_01410 | BAC0181\|glpF\|sp\|P0AER0\|GLPF_ECOLI | 89.362 | 282 | 29 | 1 | 1 | 282 | 1 | 281 | 0 | 515 | 100 | BAC0181\|glpF\|sp\|P0AER0\|GLPF_ECOLI |
| 15682_chromosome | ibpA | *Phytobacter ursingii* | Pu-PT2 | | NEFBOC_04200 | BAC0194\|ibpA\|sp\|P0C054\|IBPA_ECOLI | 94.161 | 137 | 8 | 0 | 1 | 137 | 1 | 137 | 1.9e-95 | 266 | 100 | BAC0194\|ibpA\|sp\|P0C054\|IBPA_ECOLI |
| 15682_chromosome | ibpB | *Phytobacter ursingii* | Pu-PT2 | | NEFBOC_04201 | BAC0195\|ibpB\|sp\|P0C058\|IBPB_ECOLI | 80.986 | 142 | 27 | 0 | 1 | 142 | 1 | 142 | 5,01E-70 | 243 | 100 | BAC0195\|ibpB\|sp\|P0C058\|IBPB_ECOLI |
| 15682_chromosome | iclR | *Phytobacter ursingii* | Pu-PT2 | | NEFBOC_03484 | BAC0196\|iclR\|sp\|P16528\|ICLR_ECOLI | 87.591 | 274 | 34 | 0 | 1 | 274 | 1 | 274 | 0 | 496 | 99 | BAC0196\|iclR\|sp\|P16528\|ICLR_ECOLI |
| 15682_chromosome | kexD | *Phytobacter ursingii* | Pu-PT2 | | NEFBOC_04892 | BAC0492\|kexD\|tr\|A6TA71\|A6TA71_KLEP7 | 86.307 | 1037 | 142 | 0 | 1 | 1037 | 1 | 1037 | 0 | 1838 | 99 | BAC0492\|kexD\|tr\|A6TA71\|A6TA71_KLEP7 |
| 15682_chromosome | kpnE | *Phytobacter ursingii* | Pu-PT2 | | NEFBOC_00663 | BAC0476\|kpnE\|tr\|C4X7Z3\|C4X7Z3_KLEPN | 81.667 | 120 | 22 | 0 | 1 | 120 | 1 | 120 | 7.34e-65 | 188 | 100 | BAC0476\|kpnE\|tr\|C4X7Z3\|C4X7Z3_KLEPN |
| 15682_chromosome | kpnF | *Phytobacter ursingii* | Pu-PT2 | | NEFBOC_00662 | BAC0477\|kpnF\|tr\|C4X7Z4\|C4X7Z4_KLEPN | 82.569 | 109 | 19 | 0 | 1 | 109 | 1 | 109 | 1.02e-61 | 179 | 100 | BAC0477\|kpnF\|tr\|C4X7Z4\|C4X7Z4_KLEPN |
| 15682_chromosome | kpnO | *Phytobacter ursingii* | Pu-PT2 | | NEFBOC_03813 | BAC0529\|kpnO\|tr\|C4XBC3\|C4XBC3_KLEPN | 81.333 | 375 | 58 | 3 | 1 | 373 | 1 | 365 | 0 | 603 | 100 | BAC0529\|kpnO\|tr\|C4XBC3\|C4XBC3_KLEPN |

| | | | | | | | | | | | | | | | | | |
|---|---|---|---|---|---|---|---|---|---|---|---|---|---|---|---|---|---|
| 15682_chromosome | marA | *Phytobacter ursingii* | Pu-PT2 | NEFBOC_01222 | BAC0560\|marA\|sp\|P0ACH5\|MARA_ECOLI | 92.126 | 127 | 10 | 0 | 1 | 127 | 1 | 127 | 2,63E-71 | 245 | 100 | BAC0560\|marA\|sp\|P0ACH5\|MARA_ECOLI |
| 15682_chromosome | marR | *Phytobacter ursingii* | Pu-PT2 | NEFBOC_01221 | BAC0561\|marR\|sp\|P27245\|MARR_ECOLI | 87.5 | 144 | 18 | 0 | 11 | 154 | 1 | 144 | 5,68E-79 | 266 | 94 | BAC0561\|marR\|sp\|P27245\|MARR_ECOLI |
| 15682_chromosome | mdfA/cmr | *Phytobacter ursingii* | Pu-PT2 | NEFBOC_03697 | BAC0208\|mdfA/cmr\|sp\|P0AEY8\|MDFA_ECO | 86.308 | 409 | 56 | 0 | 1 | 409 | 1 | 409 | 0 | 713 | 99 | BAC0208\|mdfA/cmr\|sp\|P0AEY8\|MDFA_ECOL |
| 15682_chromosome | mdtB/yegN | *Phytobacter ursingii* | Pu-PT2 | NEFBOC_01128 | BAC0211\|mdtB/yegN\|sp\|P76398\|MDTB_EC | 89.808 | 1040 | 106 | 0 | 1 | 1040 | 1 | 1040 | 0 | 1830 | 100 | BAC0211\|mdtB/yegN\|sp\|P76398\|MDTB_ECO |
| 15682_chromosome | mdtC/yegO | *Phytobacter ursingii* | Pu-PT2 | NEFBOC_01127 | BAC0212\|mdtC/yegO\|sp\|P76399\|MDTC_EC | 90.049 | 1025 | 102 | 0 | 1 | 1025 | 1 | 1025 | 0 | 1827 | 100 | BAC0212\|mdtC/yegO\|sp\|P76399\|MDTC_ECO |
| 15682_chromosome | mdtG/yceE | *Phytobacter ursingii* | Pu-PT2 | NEFBOC_03202 | BAC0215\|mdtG/yceE\|sp\|P25744\|MDTG_EC | 84.328 | 402 | 60 | 1 | 2 | 403 | 5 | 403 | 0 | 660 | 98 | BAC0215\|mdtG/yceE\|sp\|P25744\|MDTG_ECO |
| 15682_chromosome | mdtK/ydhE | *Phytobacter ursingii* | Pu-PT2 | NEFBOC_03426 | BAC0218\|mdtK/ydhE\|sp\|P37340\|MDTK_EC | 88.84 | 457 | 51 | 0 | 1 | 457 | 1 | 457 | 0 | 811 | 100 | BAC0218\|mdtK/ydhE\|sp\|P37340\|MDTK_ECO |
| 15682_chromosome | mgtA | *Phytobacter ursingii* | Pu-PT2 | NEFBOC_05056 | BAC0087\|mgtA\|sp\|P0ABB8\|ATMA_ECOLI | 85.794 | 901 | 125 | 1 | 1 | 901 | 1 | 898 | 0 | 1608 | 100 | BAC0087\|mgtA\|sp\|P0ABB8\|ATMA_ECOLI |
| 15682_chromosome | mntH/yfeP | *Phytobacter ursingii* | Pu-PT2 | NEFBOC_00216 | BAC0251\|mntH/yfeP\|sp\|P0A769\|MNTH_EC | 89.563 | 412 | 43 | 0 | 1 | 412 | 1 | 412 | 0 | 728 | 100 | BAC0251\|mntH/yfeP\|sp\|P0A769\|MNTH_ECO |
| 15682_chromosome | mntP/yebN | *Phytobacter ursingii* | Pu-PT2 | NEFBOC_04311 | BAC0252\|mntP/yebN\|sp\|P76264\|MNTP_EC | 84.409 | 186 | 29 | 0 | 1 | 186 | 1 | 186 | 7,45E-101 | 322 | 99 | BAC0252\|mntP/yebN\|sp\|P76264\|MNTP_ECO |
| 15682_chromosome | mntR | *Phytobacter ursingii* | Pu-PT2 | NEFBOC_00832 | BAC0253\|mntR\|sp\|P0A9F1\|MNTR_ECOLI | 88.235 | 153 | 17 | 1 | 1 | 152 | 1 | 153 | 2.04e-93 | 263 | 97 | BAC0253\|mntR\|sp\|P0A9F1\|MNTR_ECOLI |
| 15682_chromosome | modA | *Phytobacter ursingii* | Pu-PT2 | NEFBOC_00262 | BAC0609\|modA\|sp\|P37329\|MODA_ECOLI | 83.922 | 255 | 41 | 0 | 1 | 255 | 1 | 255 | 1,01E-144 | 441 | 99 | BAC0609\|modA\|sp\|P37329\|MODA_ECOLI |
| 15682_chromosome | modB | *Phytobacter ursingii* | Pu-PT2 | NEFBOC_00261 | BAC0610\|modB\|sp\|P0AF01\|MODB_ECOLI | 92.14 | 229 | 18 | 0 | 1 | 229 | 1 | 229 | 2.25e-140 | 387 | 100 | BAC0610\|modB\|sp\|P0AF01\|MODB_ECOLI |
| 15682_chromosome | modC | *Phytobacter ursingii* | Pu-PT2 | NEFBOC_00260 | BAC0611\|modC\|sp\|P09833\|MODC_ECOLI | 86.08 | 352 | 49 | 0 | 1 | 352 | 1 | 352 | 0 | 587 | 100 | BAC0611\|modC\|sp\|P09833\|MODC_ECOLI |
| 15682_chromosome | nfsA | *Phytobacter ursingii* | Pu-PT2 | NEFBOC_03682 | BAC0540\|nfsA\|sp\|P17117\|NFSA_ECOLI | 82.083 | 240 | 43 | 0 | 1 | 240 | 1 | 240 | 1,59E-129 | 402 | 100 | BAC0540\|nfsA\|sp\|P17117\|NFSA_ECOLI |
| 15682_chromosome | nikA | *Phytobacter ursingii* | Pu-PT2 | NEFBOC_04544 | BAC0270\|nikA\|sp\|P33590\|NIKA_ECOLI | 81.071 | 523 | 99 | 0 | 1 | 523 | 2 | 524 | 0 | 898 | 100 | BAC0270\|nikA\|sp\|P33590\|NIKA_ECOLI |
| 15682_chromosome | nikB | *Phytobacter ursingii* | Pu-PT2 | NEFBOC_04543 | BAC0271\|nikB\|sp\|P33591\|NIKB_ECOLI | 83.706 | 313 | 51 | 0 | 1 | 313 | 1 | 313 | 0 | 546 | 99 | BAC0271\|nikB\|sp\|P33591\|NIKB_ECOLI |
| 15682_chromosome | nikC | *Phytobacter ursingii* | Pu-PT2 | NEFBOC_04542 | BAC0272\|nikC\|sp\|P0AFA9\|NIKC_ECOLI | 85.199 | 277 | 41 | 0 | 1 | 277 | 1 | 277 | 9.89e-164 | 451 | 100 | BAC0272\|nikC\|sp\|P0AFA9\|NIKC_ECOLI |
| 15682_chromosome | nikR | *Phytobacter ursingii* | Pu-PT2 | NEFBOC_04539 | BAC0275\|nikR\|sp\|P0A6Z6\|NIKR_ECOLI | 84.848 | 132 | 20 | 0 | 1 | 132 | 1 | 132 | 3.37e-71 | 206 | 89 | BAC0275\|nikR\|sp\|P0A6Z6\|NIKR_ECOLI |
| 15682_chromosome | oqxA | *Phytobacter ursingii* | Pu-PT2 | NEFBOC_02714 | BAC0294\|oqxA\|tr\|Q69HW3\|Q69HW3_ECOL | 90.793 | 391 | 36 | 0 | 1 | 391 | 1 | 391 | 0 | 690 | 100 | BAC0294\|oqxA\|tr\|Q69HW3\|Q69HW3_ECOLX |
| 15682_chromosome | oqxB | *Phytobacter ursingii* | Pu-PT2 | NEFBOC_02715 | BAC0295\|oqxB\|tr\|Q69HW2\|Q69HW2_ECOL | 97.143 | 1050 | 30 | 0 | 1 | 1050 | 1 | 1050 | 0 | 2064 | 100 | BAC0295\|oqxB\|tr\|Q69HW2\|Q69HW2_ECOLX |
| 15682_chromosome | ostA/lptD | *Phytobacter ursingii* | Pu-PT2 | NEFBOC_04455 | BAC0296\|ostA/lptD\|sp\|P31554\|LPTD_ECOL | 82.015 | 784 | 137 | 3 | 9 | 788 | 1 | 784 | 0 | 1364 | 99 | BAC0296\|ostA/lptD\|sp\|P31554\|LPTD_ECOLI |
| 15682_chromosome | oxyRkp | *Phytobacter ursingii* | Pu-PT2 | NEFBOC_01450 | BAC0536\|oxyRkp\|tr\|C4WZN6\|C4WZN6_KLE | 97.705 | 305 | 7 | 0 | 1 | 305 | 1 | 305 | 0 | 611 | 100 | BAC0536\|oxyRkp\|tr\|C4WZN6\|C4WZN6_KLEP |
| 15682_chromosome | phoB | *Phytobacter ursingii* | Pu-PT2 | NEFBOC_03280 | BAC0530\|phoB\|tr\|C4X6T6\|C4X6T6_KLEPN | 90.991 | 222 | 20 | 0 | 1 | 222 | 15 | 236 | 3,26E-136 | 417 | 99 | BAC0530\|phoB\|tr\|C4X6T6\|C4X6T6_KLEPN |
| 15682_chromosome | phoR | *Phytobacter ursingii* | Pu-PT2 | NEFBOC_03279 | BAC0531\|phoR\|tr\|C4X6T5\|C4X6T5_KLEPN | 80.913 | 482 | 91 | 1 | 1 | 481 | 1 | 482 | 0 | 830 | 99 | BAC0531\|phoR\|tr\|C4X6T5\|C4X6T5_KLEPN |
| 15682_chromosome | pitA | *Phytobacter ursingii* | Pu-PT2 | NEFBOC_00339 | BAC0312\|pitA\|sp\|P0AFJ7\|PITA_ECOLI | 85.972 | 499 | 69 | 1 | 1 | 498 | 1 | 499 | 0 | 848 | 100 | BAC0312\|pitA\|sp\|P0AFJ7\|PITA_ECOLI |
| 15682_chromosome | pstA | *Phytobacter ursingii* | Pu-PT2 | NEFBOC_04170 | BAC0315\|pstA\|sp\|P07654\|PSTA_ECOLI | 90.847 | 295 | 27 | 0 | 1 | 295 | 1 | 295 | 0 | 538 | 100 | BAC0315\|pstA\|sp\|P07654\|PSTA_ECOLI |
| 15682_chromosome | pstB | *Phytobacter ursingii* | Pu-PT2 | NEFBOC_04171 | BAC0316\|pstB\|sp\|P0AAH0\|PSTB_ECOLI | 97.276 | 257 | 7 | 0 | 1 | 257 | 1 | 257 | 0 | 526 | 100 | BAC0316\|pstB\|sp\|P0AAH0\|PSTB_ECOLI |
| 15682_chromosome | pstC | *Phytobacter ursingii* | Pu-PT2 | NEFBOC_04169 | BAC0317\|pstC\|sp\|P0AGH8\|PSTC_ECOLI | 94.671 | 319 | 17 | 0 | 1 | 319 | 1 | 319 | 0 | 593 | 100 | BAC0317\|pstC\|sp\|P0AGH8\|PSTC_ECOLI |
| 15682_chromosome | pstS | *Phytobacter ursingii* | Pu-PT2 | NEFBOC_04168 | BAC0318\|pstS\|sp\|P0AG82\|PSTS_ECOLI | 87.861 | 346 | 42 | 0 | 1 | 346 | 1 | 346 | 0 | 602 | 100 | BAC0318\|pstS\|sp\|P0AG82\|PSTS_ECOLI |
| 15682_chromosome | rcnR/yohL | *Phytobacter ursingii* | Pu-PT2 | NEFBOC_02375 | BAC0332\|rcnR/yohL\|sp\|P64530\|RCNR_ECO | 87.778 | 90 | 11 | 0 | 1 | 90 | 1 | 90 | 2,35E-39 | 161 | 100 | BAC0332\|rcnR/yohL\|sp\|P64530\|RCNR_ECOL |
| 15682_chromosome | robA | *Phytobacter ursingii* | Pu-PT2 | NEFBOC_04392 | BAC0334\|robA\|sp\|P0ACI0\|ROB_ECOLI | 82.007 | 289 | 52 | 0 | 1 | 289 | 1 | 289 | 0 | 498 | 100 | BAC0334\|robA\|sp\|P0ACI0\|ROB_ECOLI |
| 15682_chromosome | rpoS | *Phytobacter ursingii* | Pu-PT2 | NEFBOC_03570 | BAC0335\|rpoS\|sp\|P35540\|RPOS_SHIFL | 98.788 | 330 | 4 | 0 | 1 | 330 | 1 | 330 | 0 | 652 | 100 | BAC0335\|rpoS\|sp\|P35540\|RPOS_SHIFL |
| 15682_chromosome | smdA | *Phytobacter ursingii* | Pu-PT2 | NEFBOC_00763 | BAC0353\|smdA\|tr\|A7VN01\|A7VN01_SERMA | 81.431 | 587 | 109 | 0 | 1 | 587 | 1 | 587 | 0 | 954 | 100 | BAC0353\|smdA\|tr\|A7VN01\|A7VN01_SERMA |
| 15682_chromosome | sodA | *Phytobacter ursingii* | Pu-PT2 | NEFBOC_01390 | BAC0368\|sodA\|sp\|P00448\|SODM_ECOLI | 96.602 | 206 | 7 | 0 | 1 | 206 | 1 | 206 | 5,55E-137 | 415 | 100 | BAC0368\|sodA\|sp\|P00448\|SODM_ECOLI |
| 15682_chromosome | sodB | *Phytobacter ursingii* | Pu-PT2 | NEFBOC_03436 | BAC0707\|sodB\|sp\|P0AGD3\|SODF_ECOLI | 90.674 | 193 | 18 | 0 | 1 | 193 | 1 | 193 | 4.61e-133 | 366 | 100 | BAC0707\|sodB\|sp\|P0AGD3\|SODF_ECOLI |
| 15682_chromosome | soxR | *Phytobacter ursingii* | Pu-PT2 | NEFBOC_05197 | BAC0370\|soxR\|sp\|P0ACS2\|SOXR_ECOLI | 90.132 | 152 | 15 | 0 | 1 | 152 | 1 | 152 | 3.24e-102 | 285 | 100 | BAC0370\|soxR\|sp\|P0ACS2\|SOXR_ECOLI |
| 15682_chromosome | soxS | *Phytobacter ursingii* | Pu-PT2 | NEFBOC_05196 | BAC0371\|soxS\|sp\|P0A9E2\|SOXS_ECOLI | 90.476 | 105 | 10 | 0 | 1 | 105 | 1 | 105 | 4.9e-69 | 197 | 98 | BAC0371\|soxS\|sp\|P0A9E2\|SOXS_ECOLI |
| 15682_chromosome | sugE | *Phytobacter ursingii* | Pu-PT2 | NEFBOC_00581 | BAC0378\|sugE\|sp\|P69937\|SUGE_ECOLI | 86.538 | 104 | 14 | 0 | 1 | 104 | 1 | 104 | 1.65e-58 | 171 | 99 | BAC0378\|sugE\|sp\|P69937\|SUGE_ECOLI |
| 15682_chromosome | tolC | *Phytobacter ursingii* | Pu-PT2 | NEFBOC_03118 | BAC0393\|tolC\|sp\|P02930\|TOLC_ECOLI | 86.777 | 484 | 60 | 2 | 1 | 480 | 1 | 484 | 0 | 823 | 99 | BAC0393\|tolC\|sp\|P02930\|TOLC_ECOLI |
| 15682_chromosome | ychH | *Phytobacter ursingii* | Pu-PT2 | NEFBOC_04582 | BAC0434\|ychH\|sp\|P0AB49\|YCHH_ECOLI | 86.957 | 92 | 11 | 1 | 1 | 91 | 1 | 92 | 1,89E-30 | 139 | 100 | BAC0434\|ychH\|sp\|P0AB49\|YCHH_ECOLI |
| 15682_chromosome | yieF | *Phytobacter ursingii* | Pu-PT2 | NEFBOC_04177 | BAC0541\|yieF\|sp\|P0AGE6\|YIEF_ECOLI | 83.422 | 187 | 31 | 0 | 1 | 187 | 1 | 187 | 8,88E-103 | 327 | 99 | BAC0541\|yieF\|sp\|P0AGE6\|YIEF_ECOLI |
| 15682_chromosome | zntR/yhdM | *Phytobacter ursingii* | Pu-PT2 | NEFBOC_01592 | BAC0462\|zntR/yhdM\|sp\|P0ACS5\|ZNTR_EC | 86.429 | 140 | 19 | 0 | 1 | 140 | 1 | 140 | 8.27e-91 | 255 | 99 | BAC0462\|zntR/yhdM\|sp\|P0ACS5\|ZNTR_ECO |
| 15682_chromosome | znuB/yebI | *Phytobacter ursingii* | Pu-PT2 | NEFBOC_04269 | BAC0464\|znuB/yebI\|sp\|P39832\|ZNUB_ECO | 92.337 | 261 | 20 | 0 | 1 | 261 | 1 | 261 | 7,69E-158 | 475 | 100 | BAC0464\|znuB/yebI\|sp\|P39832\|ZNUB_ECOL |
| 15682_chromosome | znuC/yebM | *Phytobacter ursingii* | Pu-PT2 | NEFBOC_04270 | BAC0465\|znuC/yebM\|sp\|P0A9X1\|ZNUC_EC | 88 | 250 | 30 | 0 | 1 | 250 | 1 | 250 | 6,78E-149 | 449 | 99 | BAC0465\|znuC/yebM\|sp\|P0A9X1\|ZNUC_ECO |
| 15682_chromosome | zraR/hydH | *Phytobacter ursingii* | Pu-PT2 | NEFBOC_00518 | BAC0467\|zraR/hydH\|sp\|P14375\|ZRAR_ECO | 81.982 | 444 | 76 | 2 | 1 | 443 | 1 | 441 | 0 | 733 | 100 | BAC0467\|zraR/hydH\|sp\|P14375\|ZRAR_ECOL |
| 15682_chromosome | zupT/ygiE | *Phytobacter ursingii* | Pu-PT2 | NEFBOC_03114 | BAC0469\|zupT/ygiE\|sp\|P0A8H3\|ZUPT_ECO | 88.803 | 259 | 27 | 1 | 1 | 259 | 1 | 257 | 9,10E-142 | 431 | 100 | BAC0469\|zupT/ygiE\|sp\|P0A8H3\|ZUPT_ECOL |
| 15682_chromosome | zur/yjbK | *Phytobacter ursingii* | Pu-PT2 | NEFBOC_05179 | BAC0470\|zur/yjbK\|sp\|P0AC51\|ZUR_ECOLI | 88.304 | 171 | 20 | 0 | 1 | 171 | 1 | 171 | 1.9e-114 | 317 | 100 | BAC0470\|zur/yjbK\|sp\|P0AC51\|ZUR_ECOLI |
| 15787_chromosome | acrA | *Phytobacter diazotrophicus* | Pd-PT3 | JCLLLD_04416 | BAC0005\|acrA\|sp\|P0AE06\|ACRA_ECOLI | 84.171 | 398 | 62 | 1 | 1 | 398 | 1 | 397 | 0 | 642 | 100 | BAC0005\|acrA\|sp\|P0AE06\|ACRA_ECOLI |
| 15787_chromosome | acrB | *Phytobacter diazotrophicus* | Pd-PT3 | JCLLLD_04417 | BAC0006\|acrB\|sp\|P31224\|ACRB_ECOLI | 89.228 | 1049 | 113 | 0 | 1 | 1049 | 1 | 1049 | 0 | 1907 | 100 | BAC0006\|acrB\|sp\|P31224\|ACRB_ECOLI |
| 15787_chromosome | acrD | *Phytobacter diazotrophicus* | Pd-PT3 | JCLLLD_01382 | BAC0563\|acrD\|tr\|Q8ZN77\|Q8ZN77_SALTY | 90.821 | 1035 | 95 | 0 | 1 | 1035 | 1 | 1035 | 0 | 1950 | 99 | BAC0563\|acrD\|tr\|Q8ZN77\|Q8ZN77_SALTY |
| 15787_chromosome | actP/yjcG | *Phytobacter diazotrophicus* | Pd-PT3 | JCLLLD_05234 | BAC0564\|actP/yjcG\|sp\|P32705\|ACTP_ECOL | 90.893 | 549 | 50 | 0 | 1 | 549 | 1 | 549 | 0 | 1010 | 100 | BAC0564\|actP/yjcG\|sp\|P32705\|ACTP_ECOLI |
| 15787_chromosome | arsC | *Phytobacter diazotrophicus* | Pd-PT3 | JCLLLD_02441 | BAC0584\|arsC\|sp\|O50595\|ARSC_ACIMA | 92.199 | 141 | 11 | 0 | 1 | 141 | 1 | 141 | 3,26E-80 | 269 | 100 | BAC0584\|arsC\|sp\|O50595\|ARSC_ACIMA |
| 15787_chromosome | baeR | *Phytobacter diazotrophicus* | Pd-PT3 | JCLLLD_01696 | BAC0039\|baeR\|sp\|P69228\|BAER_ECOLI | 93.75 | 240 | 15 | 0 | 1 | 240 | 1 | 240 | 7,63E-154 | 461 | 100 | BAC0039\|baeR\|sp\|P69228\|BAER_ECOLI |
| 15787_chromosome | bcr | *Phytobacter diazotrophicus* | Pd-PT3 | JCLLLD_01607 | BAC0041\|bcr\|sp\|P28246\|BCR_ECOLI | 85.859 | 396 | 56 | 0 | 1 | 396 | 1 | 396 | 0 | 662 | 99 | BAC0041\|bcr\|sp\|P28246\|BCR_ECOLI |
| 15787_chromosome | bhsA/ycfR/com | *Phytobacter diazotrophicus* | Pd-PT3 | JCLLLD_02100 | BAC0049\|bhsA/ycfR/comC\|sp\|P0AB40\|BHSA | 80 | 85 | 17 | 0 | 1 | 85 | 1 | 85 | 3,83E-31 | 140 | 100 | BAC0049\|bhsA/ycfR/comC\|sp\|P0AB40\|BHSA_ |
| 15787_chromosome | copA | *Phytobacter diazotrophicus* | Pd-PT3 | JCLLLD_04395 | BAC0725\|copA\|sp\|Q59385\|COPA_ECOLI | 85.012 | 834 | 124 | 1 | 1 | 833 | 1 | 834 | 0 | 1390 | 100 | BAC0725\|copA\|sp\|Q59385\|COPA_ECOLI |
| 15787_chromosome | corA | *Phytobacter diazotrophicus* | Pd-PT3 | JCLLLD_05421 | BAC0641\|corA\|sp\|P0A2R8\|CORA_SALTY | 95.253 | 316 | 15 | 0 | 1 | 316 | 1 | 316 | 0 | 616 | 100 | BAC0641\|corA\|sp\|P0A2R8\|CORA_SALTY |
| 15787_chromosome | corC | *Phytobacter diazotrophicus* | Pd-PT3 | JCLLLD_03969 | BAC0088\|corC\|sp\|P0A2L3\|CORC_SALTY | 93.836 | 292 | 17 | 1 | 1 | 291 | 1 | 292 | 0 | 529 | 100 | BAC0088\|corC\|sp\|P0A2L3\|CORC_SALTY |
| 15787_chromosome | corD | *Phytobacter diazotrophicus* | Pd-PT3 | JCLLLD_04827 | BAC0644\|corD\|sp\|Q56017\|APAG_SALTY | 85.6 | 125 | 18 | 0 | 1 | 125 | 1 | 125 | 1,25E-61 | 221 | 100 | BAC0644\|corD\|sp\|Q56017\|APAG_SALTY |
| 15787_chromosome | cpxA | *Phytobacter diazotrophicus* | Pd-PT3 | JCLLLD_05545 | BAC0532\|cpxA\|tr\|C4WZK5\|C4WZK5_KLEPN | 94.53 | 457 | 25 | 0 | 1 | 457 | 1 | 457 | 0 | 822 | 100 | BAC0532\|cpxA\|tr\|C4WZK5\|C4WZK5_KLEPN |
| 15787_chromosome | cpxR | *Phytobacter diazotrophicus* | Pd-PT3 | JCLLLD_05544 | BAC0533\|cpxR\|tr\|C4WZK6\|C4WZK6_KLEPN | 96.121 | 232 | 9 | 0 | 1 | 232 | 1 | 232 | 4.62e-155 | 425 | 100 | BAC0533\|cpxR\|tr\|C4WZK6\|C4WZK6_KLEPN |
| 15787_chromosome | cueR/ybbI | *Phytobacter diazotrophicus* | Pd-PT3 | JCLLLD_04394 | BAC0105\|cueR/ybbI\|sp\|P0A9G4\|CUER_EC | 84.328 | 134 | 21 | 0 | 1 | 134 | 1 | 134 | 2.71e-86 | 243 | 97 | BAC0105\|cueR/ybbI\|sp\|P0A9G4\|CUER_ECO |
| 15787_chromosome | cutA | *Phytobacter diazotrophicus* | Pd-PT3 | JCLLLD_05196 | BAC0113\|cutA\|sp\|P69488\|CUTA_ECOLI | 80.392 | 102 | 20 | 0 | 6 | 107 | 11 | 112 | 8.94e-61 | 177 | 95 | BAC0113\|cutA\|sp\|P69488\|CUTA_ECOLI |
| 15787_chromosome | cutE/lnt | *Phytobacter diazotrophicus* | Pd-PT3 | JCLLLD_03970 | BAC0115\|cutE/lnt\|sp\|P23930\|LNT_ECOLI | 83.398 | 512 | 85 | 0 | 1 | 512 | 1 | 512 | 0 | 882 | 100 | BAC0115\|cutE/lnt\|sp\|P23930\|LNT_ECOLI |
| 15787_chromosome | dsbA | *Phytobacter diazotrophicus* | Pd-PT3 | JCLLLD_05615 | BAC0136\|dsbA\|sp\|P0AEG4\|DSBA_ECOLI | 80.769 | 208 | 39 | 1 | 1 | 207 | 1 | 208 | 3,51E-114 | 360 | 100 | BAC0136\|dsbA\|sp\|P0AEG4\|DSBA_ECOLI |
| 15787_chromosome | dsbB | *Phytobacter diazotrophicus* | Pd-PT3 | JCLLLD_03233 | BAC0137\|dsbB\|sp\|P0A6M2\|DSBB_ECOLI | 82.955 | 176 | 30 | 0 | 1 | 176 | 1 | 176 | 1.18e-112 | 313 | 100 | BAC0137\|dsbB\|sp\|P0A6M2\|DSBB_ECOLI |
| 15787_chromosome | dsbC | *Phytobacter diazotrophicus* | Pd-PT3 | JCLLLD_00946 | BAC0138\|dsbC\|sp\|P0AEG6\|DSBC_ECOLI | 82.278 | 237 | 41 | 1 | 1 | 237 | 1 | 236 | 5,42E-135 | 412 | 100 | BAC0138\|dsbC\|sp\|P0AEG6\|DSBC_ECOLI |
| 15787_chromosome | emmdR | *Phytobacter diazotrophicus* | Pd-PT3 | JCLLLD_01892 | BAC0146\|emmdR\|tr\|D5CJ69\|D5CJ69_ENTC | 89.542 | 459 | 48 | 0 | 1 | 459 | 1 | 459 | 0 | 825 | 99 | BAC0146\|emmdR\|tr\|D5CJ69\|D5CJ69_ENTCC |
| 15787_chromosome | emrA | *Phytobacter diazotrophicus* | Pd-PT3 | JCLLLD_01159 | BAC0147\|emrA\|sp\|P27303\|EMRA_ECOLI | 83.077 | 390 | 66 | 0 | 1 | 390 | 1 | 390 | 0 | 659 | 100 | BAC0147\|emrA\|sp\|P27303\|EMRA_ECOLI |
| 15787_chromosome | emrB | *Phytobacter diazotrophicus* | Pd-PT3 | JCLLLD_01158 | BAC0148\|emrB\|sp\|P0AEJ0\|EMRB_ECOLI | 94.024 | 502 | 30 | 0 | 1 | 502 | 1 | 502 | 0 | 939 | 98 | BAC0148\|emrB\|sp\|P0AEJ0\|EMRB_ECOLI |
| 15787_chromosome | emrD | *Phytobacter diazotrophicus* | Pd-PT3 | JCLLLD_00025 | BAC0149\|emrD\|sp\|P31442\|EMRD_ECOLI | 82.564 | 390 | 68 | 0 | 1 | 390 | 1 | 390 | 0 | 567 | 94 | BAC0149\|emrD\|sp\|P31442\|EMRD_ECOLI |
| 15787_chromosome | emrR | *Phytobacter diazotrophicus* | Pd-PT3 | JCLLLD_01160 | BAC0559\|emrR\|sp\|P0ACR9\|MPRA_ECOLI | 91.429 | 175 | 15 | 0 | 1 | 175 | 1 | 175 | 1,52E-105 | 335 | 99 | BAC0559\|emrR\|sp\|P0ACR9\|MPRA_ECOLI |
| 15787_chromosome | fabI | *Phytobacter diazotrophicus* | Pd-PT3 | JCLLLD_02850 | BAC0156\|fabI\|sp\|P0AEK4\|FABI_ECOLI | 93.893 | 262 | 16 | 0 | 1 | 262 | 1 | 262 | 0 | 510 | 100 | BAC0156\|fabI\|sp\|P0AEK4\|FABI_ECOLI |
| 15787_chromosome | fieF/yiip | *Phytobacter diazotrophicus* | Pd-PT3 | JCLLLD_05542 | BAC0167\|fieF/yiip\|sp\|P69380\|FIEF_ECOLI | 88.356 | 292 | 34 | 0 | 1 | 292 | 1 | 292 | 0 | 516 | 99 | BAC0167\|fieF/yiip\|sp\|P69380\|FIEF_ECOLI |
| 15787_chromosome | glpF | *Phytobacter diazotrophicus* | Pd-PT3 | JCLLLD_05529 | BAC0181\|glpF\|sp\|P0AER0\|GLPF_ECOLI | 89.362 | 282 | 29 | 1 | 1 | 282 | 1 | 281 | 0 | 515 | 100 | BAC0181\|glpF\|sp\|P0AER0\|GLPF_ECOLI |
| 15787_chromosome | ibpA | *Phytobacter diazotrophicus* | Pd-PT3 | JCLLLD_00017 | BAC0194\|ibpA\|sp\|P0C054\|IBPA_ECOLI | 94.161 | 137 | 8 | 0 | 1 | 137 | 1 | 137 | 9,34E-80 | 265 | 100 | BAC0194\|ibpA\|sp\|P0C054\|IBPA_ECOLI |
| 15787_chromosome | ibpB | *Phytobacter diazotrophicus* | Pd-PT3 | JCLLLD_00018 | BAC0195\|ibpB\|sp\|P0C058\|IBPB_ECOLI | 80.986 | 142 | 27 | 0 | 1 | 142 | 1 | 142 | 2,54E-70 | 244 | 100 | BAC0195\|ibpB\|sp\|P0C058\|IBPB_ECOLI |
| 15787_chromosome | iclR | *Phytobacter diazotrophicus* | Pd-PT3 | JCLLLD_05304 | BAC0196\|iclR\|sp\|P16528\|ICLR_ECOLI | 87.591 | 274 | 34 | 0 | 1 | 274 | 1 | 274 | 0 | 497 | 99 | BAC0196\|iclR\|sp\|P16528\|ICLR_ECOLI |
| 15787_chromosome | kexD | *Phytobacter diazotrophicus* | Pd-PT3 | JCLLLD_02362 | BAC0492\|kexD\|tr\|A6TA71\|A6TA71_KLEP7 | 86.21 | 1037 | 143 | 0 | 1 | 1037 | 1 | 1037 | 0 | 1838 | 99 | BAC0492\|kexD\|tr\|A6TA71\|A6TA71_KLEP7 |
| 15787_chromosome | kpnE | *Phytobacter diazotrophicus* | Pd-PT3 | JCLLLD_02461 | BAC0476\|kpnE\|tr\|C4X7Z3\|C4X7Z3_KLEPN | 81.667 | 120 | 22 | 0 | 1 | 120 | 1 | 120 | 1.63e-65 | 189 | 100 | BAC0476\|kpnE\|tr\|C4X7Z3\|C4X7Z3_KLEPN |
| 15787_chromosome | kpnF | *Phytobacter diazotrophicus* | Pd-PT3 | JCLLLD_02462 | BAC0477\|kpnF\|tr\|C4X7Z4\|C4X7Z4_KLEPN | 83.486 | 109 | 18 | 0 | 1 | 109 | 1 | 109 | 6.4e-63 | 182 | 100 | BAC0477\|kpnF\|tr\|C4X7Z4\|C4X7Z4_KLEPN |
| 15787_chromosome | kpnO | *Phytobacter diazotrophicus* | Pd-PT3 | JCLLLD_01586 | BAC0529\|kpnO\|tr\|C4XBC3\|C4XBC3_KLEPN | 82.667 | 375 | 53 | 3 | 1 | 373 | 1 | 365 | 0 | 607 | 100 | BAC0529\|kpnO\|tr\|C4XBC3\|C4XBC3_KLEPN |
| 15787_chromosome | marA | *Phytobacter diazotrophicus* | Pd-PT3 | JCLLLD_02544 | BAC0560\|marA\|sp\|P0ACH5\|MARA_ECOLI | 92.126 | 127 | 10 | 0 | 1 | 127 | 1 | 127 | 2,63E-71 | 245 | 100 | BAC0560\|marA\|sp\|P0ACH5\|MARA_ECOLI |
| 15787_chromosome | marR | *Phytobacter diazotrophicus* | Pd-PT3 | JCLLLD_02545 | BAC0561\|marR\|sp\|P27245\|MARR_ECOLI | 87.5 | 144 | 18 | 0 | 11 | 154 | 1 | 144 | 5,68E-79 | 266 | 94 | BAC0561\|marR\|sp\|P27245\|MARR_ECOLI |
| 15787_chromosome | mdfA/cmr | *Phytobacter diazotrophicus* | Pd-PT3 | JCLLLD_03747 | BAC0208\|mdfA/cmr\|sp\|P0AEY8\|MDFA_ECO | 86.797 | 409 | 54 | 0 | 1 | 409 | 1 | 409 | 0 | 714 | 99 | BAC0208\|mdfA/cmr\|sp\|P0AEY8\|MDFA_ECOL |
| 15787_chromosome | mdtB/yegN | *Phytobacter diazotrophicus* | Pd-PT3 | JCLLLD_01700 | BAC0211\|mdtB/yegN\|sp\|P76398\|MDTB_EC | 90.192 | 1040 | 102 | 0 | 1 | 1040 | 1 | 1040 | 0 | 1835 | 100 | BAC0211\|mdtB/yegN\|sp\|P76398\|MDTB_ECO |
| 15787_chromosome | mdtC/yegO | *Phytobacter diazotrophicus* | Pd-PT3 | JCLLLD_01699 | BAC0212\|mdtC/yegO\|sp\|P76399\|MDTC_EC | 89.561 | 1025 | 107 | 0 | 1 | 1025 | 1 | 1025 | 0 | 1818 | 100 | BAC0212\|mdtC/yegO\|sp\|P76399\|MDTC_ECO |
| 15787_chromosome | mdtG/yceE | *Phytobacter diazotrophicus* | Pd-PT3 | JCLLLD_02038 | BAC0215\|mdtG/yceE\|sp\|P25744\|MDTG_EC | 83.168 | 404 | 68 | 0 | 2 | 405 | 5 | 408 | 0 | 660 | 98 | BAC0215\|mdtG/yceE\|sp\|P25744\|MDTG_ECO |
| 15787_chromosome | mdtK/ydhE | *Phytobacter diazotrophicus* | Pd-PT3 | JCLLLD_02261 | BAC0218\|mdtK/ydhE\|sp\|P37340\|MDTK_EC | 89.278 | 457 | 49 | 0 | 1 | 457 | 1 | 457 | 0 | 814 | 100 | BAC0218\|mdtK/ydhE\|sp\|P37340\|MDTK_ECO |
| 15787_chromosome | mgtA | *Phytobacter diazotrophicus* | Pd-PT3 | JCLLLD_05065 | BAC0087\|mgtA\|sp\|P0ABB8\|ATMA_ECOLI | 85.017 | 901 | 132 | 1 | 1 | 901 | 1 | 898 | 0 | 1597 | 100 | BAC0087\|mgtA\|sp\|P0ABB8\|ATMA_ECOLI |

| | | | | | | | | | | | | | | | | | | |
|---|---|---|---|---|---|---|---|---|---|---|---|---|---|---|---|---|---|---|
| 15787_chromosome | mntH/yfeP | *Phytobacter diazotrophicus* | Pd-PT3 | | JCLLLD_01423 | BAC0251\|mntH/yfeP\|sp\|P0A769\|MNTH_ECO | 90.291 | 412 | 40 | 0 | 1 | 412 | 1 | 412 | 0 | 731 | 100 | BAC0251\|mntH/yfeP\|sp\|P0A769\|MNTH_ECOL |
| 15787_chromosome | mntP/yebN | *Phytobacter diazotrophicus* | Pd-PT3 | | JCLLLD_03360 | BAC0252\|mntP/yebN\|sp\|P76264\|MNTP_ECO | 82.796 | 186 | 32 | 0 | 1 | 186 | 1 | 186 | 2.72e-113 | 316 | 99 | BAC0252\|mntP/yebN\|sp\|P76264\|MNTP_ECO |
| 15787_chromosome | mntR | *Phytobacter diazotrophicus* | Pd-PT3 | | JCLLLD_03827 | BAC0253\|mntR\|sp\|P0A9F1\|MNTR_ECOLI | 89.542 | 153 | 15 | 1 | 1 | 152 | 1 | 153 | 6,73E-81 | 269 | 97 | BAC0253\|mntR\|sp\|P0A9F1\|MNTR_ECOLI |
| 15787_chromosome | modA | *Phytobacter diazotrophicus* | Pd-PT3 | | JCLLLD_03886 | BAC0609\|modA\|sp\|P37329\|MODA_ECOLI | 83.922 | 255 | 41 | 0 | 1 | 255 | 1 | 255 | 1,33E-144 | 441 | 99 | BAC0609\|modA\|sp\|P37329\|MODA_ECOLI |
| 15787_chromosome | modB | *Phytobacter diazotrophicus* | Pd-PT3 | | JCLLLD_03885 | BAC0610\|modB\|sp\|P0AF01\|MODB_ECOLI | 91.703 | 229 | 19 | 0 | 1 | 229 | 1 | 229 | 1.23e-140 | 388 | 100 | BAC0610\|modB\|sp\|P0AF01\|MODB_ECOLI |
| 15787_chromosome | modC | *Phytobacter diazotrophicus* | Pd-PT3 | | JCLLLD_03884 | BAC0611\|modC\|sp\|P09833\|MODC_ECOLI | 85.795 | 352 | 50 | 0 | 1 | 352 | 1 | 352 | 0 | 582 | 100 | BAC0611\|modC\|sp\|P09833\|MODC_ECOLI |
| 15787_chromosome | modE | *Phytobacter diazotrophicus* | Pd-PT3 | | JCLLLD_03889 | BAC0608\|modE\|sp\|P0A9G8\|MODE_ECOLI | 81.679 | 262 | 48 | 0 | 1 | 262 | 1 | 262 | 7.09e-141 | 392 | 100 | BAC0608\|modE\|sp\|P0A9G8\|MODE_ECOLI |
| 15787_chromosome | nfsA | *Phytobacter diazotrophicus* | Pd-PT3 | | JCLLLD_03732 | BAC0540\|nfsA\|sp\|P17117\|NFSA_ECOLI | 81.25 | 240 | 45 | 0 | 1 | 240 | 1 | 240 | 1,02E-127 | 397 | 100 | BAC0540\|nfsA\|sp\|P17117\|NFSA_ECOLI |
| 15787_chromosome | nikA | *Phytobacter diazotrophicus* | Pd-PT3 | | JCLLLD_00308 | BAC0270\|nikA\|sp\|P33590\|NIKA_ECOLI | 80.688 | 523 | 101 | 0 | 1 | 523 | 2 | 524 | 0 | 897 | 100 | BAC0270\|nikA\|sp\|P33590\|NIKA_ECOLI |
| 15787_chromosome | nikB | *Phytobacter diazotrophicus* | Pd-PT3 | | JCLLLD_00307 | BAC0271\|nikB\|sp\|P33591\|NIKB_ECOLI | 84.076 | 314 | 50 | 0 | 1 | 314 | 1 | 314 | 0 | 548 | 100 | BAC0271\|nikB\|sp\|P33591\|NIKB_ECOLI |
| 15787_chromosome | nikC | *Phytobacter diazotrophicus* | Pd-PT3 | | JCLLLD_00306 | BAC0272\|nikC\|sp\|P0AFA9\|NIKC_ECOLI | 84.477 | 277 | 43 | 0 | 1 | 277 | 1 | 277 | 5.59e-163 | 449 | 100 | BAC0272\|nikC\|sp\|P0AFA9\|NIKC_ECOLI |
| 15787_chromosome | nikR | *Phytobacter diazotrophicus* | Pd-PT3 | | JCLLLD_00303 | BAC0275\|nikR\|sp\|P0A6Z6\|NIKR_ECOLI | 82.576 | 132 | 23 | 0 | 1 | 132 | 1 | 132 | 1.74e-68 | 199 | 89 | BAC0275\|nikR\|sp\|P0A6Z6\|NIKR_ECOLI |
| 15787_chromosome | oqxA | *Phytobacter diazotrophicus* | Pd-PT3 | | JCLLLD_03105 | BAC0294\|oqxA\|tr\|Q69HW3\|Q69HW3_ECOL | 90.793 | 391 | 36 | 0 | 1 | 391 | 1 | 391 | 0 | 683 | 100 | BAC0294\|oqxA\|tr\|Q69HW3\|Q69HW3_ECOLX |
| 15787_chromosome | oqxB | *Phytobacter diazotrophicus* | Pd-PT3 | | JCLLLD_03106 | BAC0295\|oqxB\|tr\|Q69HW2\|Q69HW2_ECOL | 96.952 | 1050 | 32 | 0 | 1 | 1050 | 1 | 1050 | 0 | 2056 | 100 | BAC0295\|oqxB\|tr\|Q69HW2\|Q69HW2_ECOLX |
| 15787_chromosome | ostA/lptD | *Phytobacter diazotrophicus* | Pd-PT3 | | JCLLLD_04823 | BAC0296\|ostA/lptD\|sp\|P31554\|LPTD_ECOLI | 81.656 | 785 | 139 | 4 | 9 | 789 | 1 | 784 | 0 | 1356 | 99 | BAC0296\|ostA/lptD\|sp\|P31554\|LPTD_ECOLI |
| 15787_chromosome | oxyRkp | *Phytobacter diazotrophicus* | Pd-PT3 | | JCLLLD_05491 | BAC0536\|oxyRkp\|tr\|C4WZN6\|C4WZN6_KLE | 97.705 | 305 | 7 | 0 | 1 | 305 | 1 | 305 | 0 | 611 | 100 | BAC0536\|oxyRkp\|tr\|C4WZN6\|C4WZN6_KLEP |
| 15787_chromosome | phoB | *Phytobacter diazotrophicus* | Pd-PT3 | | JCLLLD_02122 | BAC0530\|phoB\|tr\|C4X6T6\|C4X6T6_KLEPN | 90.991 | 222 | 20 | 0 | 1 | 222 | 15 | 236 | 3,26E-136 | 417 | 99 | BAC0530\|phoB\|tr\|C4X6T6\|C4X6T6_KLEPN |
| 15787_chromosome | phoR | *Phytobacter diazotrophicus* | Pd-PT3 | | JCLLLD_02121 | BAC0531\|phoR\|tr\|C4X6T5\|C4X6T5_KLEPN | 81.59 | 478 | 87 | 1 | 1 | 477 | 5 | 482 | 0 | 827 | 99 | BAC0531\|phoR\|tr\|C4X6T5\|C4X6T5_KLEPN |
| 15787_chromosome | pitA | *Phytobacter diazotrophicus* | Pd-PT3 | | JCLLLD_00266 | BAC0312\|pitA\|sp\|P0AFJ7\|PITA_ECOLI | 86.172 | 499 | 68 | 1 | 1 | 498 | 1 | 499 | 0 | 848 | 100 | BAC0312\|pitA\|sp\|P0AFJ7\|PITA_ECOLI |
| 15787_chromosome | pstA | *Phytobacter diazotrophicus* | Pd-PT3 | | JCLLLD_05656 | BAC0315\|pstA\|sp\|P07654\|PSTA_ECOLI | 91.525 | 295 | 25 | 0 | 1 | 295 | 1 | 295 | 0 | 544 | 100 | BAC0315\|pstA\|sp\|P07654\|PSTA_ECOLI |
| 15787_chromosome | pstB | *Phytobacter diazotrophicus* | Pd-PT3 | | JCLLLD_05657 | BAC0316\|pstB\|sp\|P0AAH0\|PSTB_ECOLI | 97.276 | 257 | 7 | 0 | 1 | 257 | 1 | 257 | 0 | 526 | 100 | BAC0316\|pstB\|sp\|P0AAH0\|PSTB_ECOLI |
| 15787_chromosome | pstC | *Phytobacter diazotrophicus* | Pd-PT3 | | JCLLLD_05655 | BAC0317\|pstC\|sp\|P0AGH8\|PSTC_ECOLI | 94.984 | 319 | 16 | 0 | 1 | 319 | 1 | 319 | 0 | 594 | 100 | BAC0317\|pstC\|sp\|P0AGH8\|PSTC_ECOLI |
| 15787_chromosome | pstS | *Phytobacter diazotrophicus* | Pd-PT3 | | JCLLLD_05654 | BAC0318\|pstS\|sp\|P0AG82\|PSTS_ECOLI | 87.861 | 346 | 42 | 0 | 1 | 346 | 1 | 346 | 0 | 602 | 100 | BAC0318\|pstS\|sp\|P0AG82\|PSTS_ECOLI |
| 15787_chromosome | rcnR/yohL | *Phytobacter diazotrophicus* | Pd-PT3 | | JCLLLD_01298 | BAC0332\|rcnR/yohL\|sp\|P64530\|RCNR_ECO | 87.778 | 90 | 11 | 0 | 1 | 90 | 1 | 90 | 2,23E-39 | 161 | 100 | BAC0332\|rcnR/yohL\|sp\|P64530\|RCNR_ECOL |
| 15787_chromosome | robA | *Phytobacter diazotrophicus* | Pd-PT3 | | JCLLLD_04891 | BAC0334\|robA\|sp\|P0ACI0\|ROB_ECOLI | 81.661 | 289 | 53 | 0 | 1 | 289 | 1 | 289 | 0 | 496 | 100 | BAC0334\|robA\|sp\|P0ACI0\|ROB_ECOLI |
| 15787_chromosome | rpoS | *Phytobacter diazotrophicus* | Pd-PT3 | | JCLLLD_01078 | BAC0335\|rpoS\|sp\|P35540\|RPOS_SHIFL | 98.788 | 330 | 4 | 0 | 1 | 330 | 1 | 330 | 0 | 652 | 100 | BAC0335\|rpoS\|sp\|P35540\|RPOS_SHIFL |
| 15787_chromosome | smdA | *Phytobacter diazotrophicus* | Pd-PT3 | | JCLLLD_04450 | BAC0353\|smdA\|tr\|A7VN01\|A7VN01_SERMA | 81.261 | 587 | 110 | 0 | 1 | 587 | 1 | 587 | 0 | 951 | 100 | BAC0353\|smdA\|tr\|A7VN01\|A7VN01_SERMA |
| 15787_chromosome | sodA | *Phytobacter diazotrophicus* | Pd-PT3 | | JCLLLD_05549 | BAC0368\|sodA\|sp\|P00448\|SODM_ECOLI | 97.087 | 206 | 6 | 0 | 1 | 206 | 1 | 206 | 1,32E-136 | 417 | 100 | BAC0368\|sodA\|sp\|P00448\|SODM_ECOLI |
| 15787_chromosome | sodB | *Phytobacter diazotrophicus* | Pd-PT3 | | JCLLLD_02272 | BAC0707\|sodB\|sp\|P0AGD3\|SODF_ECOLI | 90.674 | 193 | 18 | 0 | 1 | 193 | 1 | 193 | 2,05E-117 | 367 | 100 | BAC0707\|sodB\|sp\|P0AGD3\|SODF_ECOLI |
| 15787_chromosome | soxR | *Phytobacter diazotrophicus* | Pd-PT3 | | JCLLLD_05244 | BAC0370\|soxR\|sp\|P0ACS2\|SOXR_ECOLI | 88.816 | 152 | 17 | 0 | 1 | 152 | 1 | 152 | 7,89E-86 | 281 | 100 | BAC0370\|soxR\|sp\|P0ACS2\|SOXR_ECOLI |
| 15787_chromosome | soxS | *Phytobacter diazotrophicus* | Pd-PT3 | | JCLLLD_05245 | BAC0371\|soxS\|sp\|P0A9E2\|SOXS_ECOLI | 90.476 | 105 | 10 | 0 | 1 | 105 | 1 | 105 | 3.8e-69 | 197 | 98 | BAC0371\|soxS\|sp\|P0A9E2\|SOXS_ECOLI |
| 15787_chromosome | sugE | *Phytobacter diazotrophicus* | Pd-PT3 | | JCLLLD_05180 | BAC0378\|sugE\|sp\|P69937\|SUGE_ECOLI | 87.5 | 104 | 13 | 0 | 1 | 104 | 1 | 104 | 3.32e-59 | 172 | 99 | BAC0378\|sugE\|sp\|P69937\|SUGE_ECOLI |
| 15787_chromosome | tolC | *Phytobacter diazotrophicus* | Pd-PT3 | | JCLLLD_00758 | BAC0393\|tolC\|sp\|P02930\|TOLC_ECOLI | 86.57 | 484 | 61 | 2 | 1 | 480 | 1 | 484 | 0 | 825 | 99 | BAC0393\|tolC\|sp\|P02930\|TOLC_ECOLI |
| 15787_chromosome | ychH | *Phytobacter diazotrophicus* | Pd-PT3 | | JCLLLD_02948 | BAC0434\|ychH\|sp\|P0AB49\|YCHH_ECOLI | 86.957 | 92 | 11 | 1 | 1 | 91 | 1 | 92 | 1,89E-30 | 139 | 100 | BAC0434\|ychH\|sp\|P0AB49\|YCHH_ECOLI |
| 15787_chromosome | yieF | *Phytobacter diazotrophicus* | Pd-PT3 | | JCLLLD_05664 | BAC0541\|yieF\|sp\|P0AGE6\|YIEF_ECOLI | 86.631 | 187 | 25 | 0 | 1 | 187 | 1 | 187 | 2.62e-122 | 338 | 99 | BAC0541\|yieF\|sp\|P0AGE6\|YIEF_ECOLI |
| 15787_chromosome | zntR/yhdM | *Phytobacter diazotrophicus* | Pd-PT3 | | JCLLLD_00477 | BAC0462\|zntR/yhdM\|sp\|P0ACS5\|ZNTR_ECO | 86.861 | 137 | 18 | 0 | 1 | 137 | 1 | 137 | 9.85e-90 | 252 | 99 | BAC0462\|zntR/yhdM\|sp\|P0ACS5\|ZNTR_ECO |
| 15787_chromosome | znuB/yebI | *Phytobacter diazotrophicus* | Pd-PT3 | | JCLLLD_03404 | BAC0464\|znuB/yebI\|sp\|P39832\|ZNUB_ECOL | 93.87 | 261 | 16 | 0 | 1 | 261 | 1 | 261 | 3,38E-160 | 481 | 100 | BAC0464\|znuB/yebI\|sp\|P39832\|ZNUB_ECOL |
| 15787_chromosome | znuC/yebM | *Phytobacter diazotrophicus* | Pd-PT3 | | JCLLLD_03403 | BAC0465\|znuC/yebM\|sp\|P0A9X1\|ZNUC_EC | 88.4 | 250 | 29 | 0 | 1 | 250 | 1 | 250 | 5,21E-150 | 452 | 99 | BAC0465\|znuC/yebM\|sp\|P0A9X1\|ZNUC_ECO |
| 15787_chromosome | zraR/hydH | *Phytobacter diazotrophicus* | Pd-PT3 | | JCLLLD_05320 | BAC0467\|zraR/hydH\|sp\|P14375\|ZRAR_ECO | 83.296 | 443 | 72 | 1 | 1 | 443 | 1 | 441 | 0 | 745 | 100 | BAC0467\|zraR/hydH\|sp\|P14375\|ZRAR_ECOL |
| 15787_chromosome | zupT/ygiE | *Phytobacter diazotrophicus* | Pd-PT3 | | JCLLLD_00754 | BAC0469\|zupT/ygiE\|sp\|P0A8H3\|ZUPT_ECO | 88.803 | 259 | 27 | 1 | 1 | 259 | 1 | 257 | 9,00E-142 | 431 | 100 | BAC0469\|zupT/ygiE\|sp\|P0A8H3\|ZUPT_ECOL |
| 15787_chromosome | zur/yjbK | *Phytobacter diazotrophicus* | Pd-PT3 | | JCLLLD_05265 | BAC0470\|zur/yjbK\|sp\|P0AC51\|ZUR_ECOLI | 88.304 | 171 | 20 | 0 | 1 | 171 | 1 | 171 | 2.17e-114 | 317 | 100 | BAC0470\|zur/yjbK\|sp\|P0AC51\|ZUR_ECOLI |
| 15787_plasmid_AA831 | arsB | *Phytobacter diazotrophicus* | Pd-PT3 | 2 | OECBOO_0052 | BAC0577\|arsB\|sp\|P74985\|ARSB_YEREN | 90.676 | 429 | 40 | 0 | 27 | 455 | 1 | 429 | 0 | 762 | 94 | BAC0577\|arsB\|sp\|P74985\|ARSB_YEREN |
| 15787_plasmid_AA831 | arsC | *Phytobacter diazotrophicus* | Pd-PT3 | 2 | OECBOO_0053 | BAC0584\|arsC\|sp\|O50595\|ARSC_ACIMA | 85.106 | 141 | 21 | 0 | 1 | 141 | 1 | 141 | 2.38e-93 | 261 | 100 | BAC0584\|arsC\|sp\|O50595\|ARSC_ACIMA |
| 15787_plasmid_AA831 | arsH | *Phytobacter diazotrophicus* | Pd-PT3 | 2 | OECBOO_0050 | BAC0034\|arsH\|tr\|E8PS81\|E8PS81_YERPE | 91.379 | 232 | 20 | 0 | 1 | 232 | 1 | 232 | 6.52e-163 | 445 | 100 | BAC0034\|arsH\|tr\|E8PS81\|E8PS81_YERPE |
| 15787_plasmid_AA831 | arsR | *Phytobacter diazotrophicus* | Pd-PT3 | 2 | OECBOO_0051 | BAC0588\|arsR\|tr\|P74986\|P74986_YEREN | 83.168 | 101 | 16 | 1 | 1 | 100 | 1 | 101 | 2.19e-60 | 176 | 94 | BAC0588\|arsR\|tr\|P74986\|P74986_YEREN |
| 15787_plasmid_AA831 | chrA | *Phytobacter diazotrophicus* | Pd-PT3 | 2 | OECBOO_0131 | tr\|A0ABN6LZT4\|A0ABN6LZT4_9ENTR | 100 | 459 | 0 | 0 | 1 | 459 | 1 | 459 | 0 | 901 | 100 | tr\|A0ABN6LZT4\|A0ABN6LZT4_9ENTR |
| 15787_plasmid_AA831 | chrB | *Phytobacter diazotrophicus* | Pd-PT3 | 2 | OECBOO_0130 | tr\|A0ABN6LZX9\|A0ABN6LZX9_9ENTR | 100 | 325 | 0 | 0 | 1 | 325 | 1 | 325 | 0 | 665 | 100 | tr\|A0ABN6LZX9\|A0ABN6LZX9_9ENTR |
| 15787_plasmid_AA831 | merA | *Phytobacter diazotrophicus* | Pd-PT3 | 2 | OECBOO_0018 | sp\|Q51772\|MERA_PSEFL | 99.635 | 548 | 2 | 0 | 1 | 548 | 1 | 548 | 0 | 1105 | 100 | sp\|Q51772\|MERA_PSEFL |
| 15787_plasmid_AA831 | merD | *Phytobacter diazotrophicus* | Pd-PT3 | 2 | OECBOO_0017 | BAC0666\|merD\|tr\|O66018\|O66018_PSEST | 98.347 | 121 | 2 | 0 | 1 | 121 | 1 | 121 | 8.27e-83 | 233 | 100 | BAC0666\|merD\|tr\|O66018\|O66018_PSEST |
| 15787_plasmid_AA831 | merE | *Phytobacter diazotrophicus* | Pd-PT3 | 2 | OECBOO_0016 | BAC0672\|merE\|tr\|Q79BE4\|Q79BE4_PSEST | 100 | 78 | 0 | 0 | 1 | 78 | 1 | 78 | 3,10E-38 | 157 | 100 | BAC0672\|merE\|tr\|Q79BE4\|Q79BE4_PSEST |
| 15787_plasmid_AA831 | merF | *Phytobacter diazotrophicus* | Pd-PT3 | 2 | OECBOO_0019 | BAC0228\|merF\|tr\|Q2QCN0\|Q2QCN0_9PSED | 100 | 81 | 0 | 0 | 1 | 81 | 1 | 81 | 8,24E-40 | 159 | 100 | BAC0228\|merF\|tr\|Q2QCN0\|Q2QCN0_9PSED |
| 15787_plasmid_AA831 | merP | *Phytobacter diazotrophicus* | Pd-PT3 | 2 | OECBOO_0020 | sp\|Q51770\|MERP_PSEFL | 100 | 91 | 0 | 0 | 1 | 91 | 1 | 91 | 4.01e-62 | 179 | 100 | sp\|Q51770\|MERP_PSEFL |
| 15787_plasmid_AA831 | merR2 | *Phytobacter diazotrophicus* | Pd-PT3 | 2 | OECBOO_0022 | BAC0688\|merR2\|tr\|Q79B70\|Q79B70_PSEST | 94.444 | 144 | 8 | 0 | 1 | 144 | 1 | 144 | 1,18E-85 | 283 | 100 | BAC0688\|merR2\|tr\|Q79B70\|Q79B70_PSEST |
| 15787_plasmid_AA831 | merT | *Phytobacter diazotrophicus* | Pd-PT3 | 2 | OECBOO_0021 | sp\|Q51769\|MERT_PSEFL | 99.138 | 116 | 1 | 0 | 1 | 116 | 1 | 116 | 4,95E-63 | 223 | 100 | sp\|Q51769\|MERT_PSEFL |
| 15787_plasmid_AA831 | ncrA | *Phytobacter diazotrophicus* | Pd-PT3 | 2 | OECBOO_0126 | BAC0263\|ncrA\|tr\|Q06VT3\|Q06VT3_9BACT | 100 | 432 | 0 | 0 | 1 | 432 | 1 | 432 | 0 | 865 | 100 | BAC0263\|ncrA\|tr\|Q06VT3\|Q06VT3_9BACT |
| 15787_plasmid_AA831 | ncrB | *Phytobacter diazotrophicus* | Pd-PT3 | 2 | OECBOO_0125 | BAC0264\|ncrB\|tr\|Q06VT2\|Q06VT2_9BACT | 100 | 89 | 0 | 0 | 1 | 89 | 1 | 89 | 1.15e-61 | 177 | 100 | BAC0264\|ncrB\|tr\|Q06VT2\|Q06VT2_9BACT |
| 15787_plasmid_AA831 | ncrC | *Phytobacter diazotrophicus* | Pd-PT3 | 2 | OECBOO_0124 | BAC0265\|ncrC\|tr\|D5CKG5\|D5CKG5_ENTCC | 100 | 376 | 0 | 0 | 1 | 376 | 1 | 376 | 0 | 768 | 100 | BAC0265\|ncrC\|tr\|D5CKG5\|D5CKG5_ENTCC |
| 15787_plasmid_AA831 | ncrY | *Phytobacter diazotrophicus* | Pd-PT3 | 2 | OECBOO_0123 | BAC0266\|ncrY\|tr\|Q06VT0\|Q06VT0_9BACT | 100 | 136 | 0 | 0 | 1 | 136 | 5 | 140 | 1,67E-85 | 282 | 100 | BAC0266\|ncrY\|tr\|Q06VT0\|Q06VT0_9BACT |
| 15787_plasmid_AA831 | pcoA | *Phytobacter diazotrophicus* | Pd-PT3 | 2 | OECBOO_0068 | BAC0303\|pcoA\|sp\|Q47452\|PCOA_ECOLX | 100 | 605 | 0 | 0 | 1 | 605 | 1 | 605 | 0 | 1255 | 100 | BAC0303\|pcoA\|sp\|Q47452\|PCOA_ECOLX |
| 15787_plasmid_AA831 | pcoB | *Phytobacter diazotrophicus* | Pd-PT3 | 2 | OECBOO_0067 | BAC0304\|pcoB\|sp\|Q47453\|PCOB_ECOLX | 99.662 | 296 | 1 | 0 | 3 | 298 | 1 | 296 | 0 | 608 | 99 | BAC0304\|pcoB\|sp\|Q47453\|PCOB_ECOLX |
| 15787_plasmid_AA831 | pcoC | *Phytobacter diazotrophicus* | Pd-PT3 | 2 | OECBOO_0066 | BAC0305\|pcoC\|sp\|Q47454\|PCOC_ECOLX | 100 | 126 | 0 | 0 | 1 | 126 | 1 | 126 | 1,04E-75 | 256 | 100 | BAC0305\|pcoC\|sp\|Q47454\|PCOC_ECOLX |
| 15787_plasmid_AA831 | pcoD | *Phytobacter diazotrophicus* | Pd-PT3 | 2 | OECBOO_0065 | BAC0306\|pcoD\|sp\|Q47455\|PCOD_ECOLX | 100 | 309 | 0 | 0 | 1 | 309 | 1 | 309 | 0 | 612 | 100 | BAC0306\|pcoD\|sp\|Q47455\|PCOD_ECOLX |
| 15787_plasmid_AA831 | pcoE | *Phytobacter diazotrophicus* | Pd-PT3 | 2 | OECBOO_0062 | BAC0307\|pcoE\|sp\|Q47459\|PCOE_ECOLX | 90.972 | 144 | 13 | 0 | 1 | 144 | 1 | 144 | 1.94e-83 | 237 | 100 | BAC0307\|pcoE\|sp\|Q47459\|PCOE_ECOLX |
| 15787_plasmid_AA831 | pcoR | *Phytobacter diazotrophicus* | Pd-PT3 | 2 | OECBOO_0064 | BAC0308\|pcoR\|sp\|Q47456\|PCOR_ECOLX | 100 | 226 | 0 | 0 | 1 | 226 | 1 | 226 | 6,75E-153 | 457 | 100 | BAC0308\|pcoR\|sp\|Q47456\|PCOR_ECOLX |
| 15787_plasmid_AA831 | pcoS | *Phytobacter diazotrophicus* | Pd-PT3 | 2 | OECBOO_0063 | BAC0309\|pcoS\|sp\|Q47457\|PCOS_ECOLX | 98.712 | 466 | 6 | 0 | 1 | 466 | 1 | 466 | 0 | 945 | 100 | BAC0309\|pcoS\|sp\|Q47457\|PCOS_ECOLX |
| 15787_plasmid_AA831 | silA | *Phytobacter diazotrophicus* | Pd-PT3 | 2 | OECBOO_0075 | BAC0341\|silA\|sp\|Q9ZHC9\|SILA_SALTM | 99.141 | 1048 | 9 | 0 | 1 | 1048 | 1 | 1048 | 0 | 2103 | 100 | BAC0341\|silA\|sp\|Q9ZHC9\|SILA_SALTM |
| 15787_plasmid_AA831 | silB | *Phytobacter diazotrophicus* | Pd-PT3 | 2 | OECBOO_0076 | BAC0342\|silB\|sp\|Q9ZHD0\|SILB_SALTM | 96.047 | 430 | 17 | 0 | 1 | 430 | 1 | 430 | 0 | 857 | 100 | BAC0342\|silB\|sp\|Q9ZHD0\|SILB_SALTM |
| 15787_plasmid_AA831 | silC | *Phytobacter diazotrophicus* | Pd-PT3 | 2 | OECBOO_0078 | BAC0343\|silC\|sp\|Q9ZHD2\|SILC_SALTM | 96.529 | 461 | 16 | 0 | 1 | 461 | 1 | 461 | 0 | 907 | 100 | BAC0343\|silC\|sp\|Q9ZHD2\|SILC_SALTM |
| 15787_plasmid_AA831 | silE | *Phytobacter diazotrophicus* | Pd-PT3 | 2 | OECBOO_0081 | BAC0344\|silE\|sp\|Q9Z4N3\|SILE_SALTM | 85.315 | 143 | 21 | 0 | 1 | 143 | 1 | 143 | 1,68E-72 | 249 | 100 | BAC0344\|silE\|sp\|Q9Z4N3\|SILE_SALTM |
| 15787_plasmid_AA831 | silF | *Phytobacter diazotrophicus* | Pd-PT3 | 2 | OECBOO_0077 | tr\|R4WBT7\|R4WBT7_KLEPN | 97.436 | 117 | 3 | 0 | 1 | 117 | 1 | 117 | 1.37e-82 | 232 | 100 | tr\|R4WBT7\|R4WBT7_KLEPN |
| 15787_plasmid_AA831 | silP | *Phytobacter diazotrophicus* | Pd-PT3 | 2 | OECBOO_0073 | BAC0346\|silP\|sp\|Q9ZHC7\|SILP_SALTM | 97.052 | 814 | 23 | 1 | 1 | 813 | 11 | 824 | 0 | 1610 | 100 | BAC0346\|silP\|sp\|Q9ZHC7\|SILP_SALTM |
| 15787_plasmid_AA831 | silR | *Phytobacter diazotrophicus* | Pd-PT3 | 2 | OECBOO_0079 | BAC0347\|silR\|sp\|Q9ZHD3\|SILR_SALTM | 92.982 | 228 | 14 | 2 | 1 | 226 | 1 | 228 | 1,07E-136 | 419 | 100 | BAC0347\|silR\|sp\|Q9ZHD3\|SILR_SALTM |
| 15787_plasmid_AA831 | silS | *Phytobacter diazotrophicus* | Pd-PT3 | 2 | OECBOO_0080 | BAC0348\|silS\|sp\|Q9ZHD4\|SILS_SALTM | 92.915 | 494 | 31 | 3 | 1 | 490 | 1 | 494 | 0 | 923 | 99 | BAC0348\|silS\|sp\|Q9ZHD4\|SILS_SALTM |
| 16004_chromosome | acrA | *Phytobacter ursingii* | Pu-PT3 | | LAJJND_04096 | BAC0005\|acrA\|sp\|P0AE06\|ACRA_ECOLI | 84.962 | 399 | 58 | 1 | 1 | 399 | 1 | 397 | 0 | 650 | 100 | BAC0005\|acrA\|sp\|P0AE06\|ACRA_ECOLI |
| 16004_chromosome | acrB | *Phytobacter ursingii* | Pu-PT3 | | LAJJND_04097 | BAC0006\|acrB\|sp\|P31224\|ACRB_ECOLI | 89.514 | 1049 | 110 | 0 | 1 | 1049 | 1 | 1049 | 0 | 1915 | 100 | BAC0006\|acrB\|sp\|P31224\|ACRB_ECOLI |
| 16004_chromosome | acrD | *Phytobacter ursingii* | Pu-PT3 | | LAJJND_01509 | BAC0563\|acrD\|tr\|Q8ZN77\|Q8ZN77_SALTY | 90.628 | 1035 | 97 | 0 | 1 | 1035 | 1 | 1035 | 0 | 1942 | 99 | BAC0563\|acrD\|tr\|Q8ZN77\|Q8ZN77_SALTY |
| 16004_chromosome | actP/yjcG | *Phytobacter ursingii* | Pu-PT3 | | LAJJND_04976 | BAC0564\|actP/yjcG\|sp\|P32705\|ACTP_ECOL | 91.075 | 549 | 49 | 0 | 1 | 549 | 1 | 549 | 0 | 1011 | 100 | BAC0564\|actP/yjcG\|sp\|P32705\|ACTP_ECOLI |
| 16004_chromosome | arsA | *Phytobacter ursingii* | Pu-PT3 | | LAJJND_03184 | BAC0571\|arsA\|sp\|O50593\|ARSA_ACIMA | 93.986 | 582 | 35 | 0 | 1 | 582 | 1 | 582 | 0 | 1119 | 99 | BAC0571\|arsA\|sp\|O50593\|ARSA_ACIMA |
| 16004_chromosome | arsB | *Phytobacter ursingii* | Pu-PT3 | | LAJJND_03183 | BAC0578\|arsB\|tr\|O50594\|O50594_ACIMU | 96.037 | 429 | 17 | 0 | 1 | 429 | 1 | 429 | 0 | 795 | 100 | BAC0578\|arsB\|tr\|O50594\|O50594_ACIMU |
| 16004_chromosome | arsC | *Phytobacter ursingii* | Pu-PT3 | | LAJJND_03182 | BAC0584\|arsC\|sp\|O50595\|ARSC_ACIMA | 93.617 | 141 | 9 | 0 | 1 | 141 | 1 | 141 | 7,23E-83 | 273 | 100 | BAC0584\|arsC\|sp\|O50595\|ARSC_ACIMA |
| 16004_chromosome | arsD | *Phytobacter ursingii* | Pu-PT3 | | LAJJND_03185 | BAC0587\|arsD\|sp\|P52148\|ARSD2_ECOLX | 92.5 | 120 | 9 | 0 | 1 | 120 | 1 | 120 | 2.04e-83 | 234 | 100 | BAC0587\|arsD\|sp\|P52148\|ARSD2_ECOLX |
| 16004_chromosome | arsR | *Phytobacter ursingii* | Pu-PT3 | | LAJJND_03186 | BAC0589\|arsR\|sp\|P15905\|ARSR1_ECOLX | 87.069 | 116 | 15 | 0 | 1 | 116 | 2 | 117 | 4.2e-74 | 211 | 100 | BAC0589\|arsR\|sp\|P15905\|ARSR1_ECOLX |
| 16004_chromosome | baeR | *Phytobacter ursingii* | Pu-PT3 | | LAJJND_01881 | BAC0039\|baeR\|sp\|P69228\|BAER_ECOLI | 93.333 | 240 | 16 | 0 | 1 | 240 | 1 | 240 | 1,82E-151 | 457 | 100 | BAC0039\|baeR\|sp\|P69228\|BAER_ECOLI |
| 16004_chromosome | bcr | *Phytobacter ursingii* | Pu-PT3 | | LAJJND_01792 | BAC0041\|bcr\|sp\|P28246\|BCR_ECOLI | 86.364 | 396 | 54 | 0 | 1 | 396 | 1 | 396 | 0 | 663 | 99 | BAC0041\|bcr\|sp\|P28246\|BCR_ECOLI |
| 16004_chromosome | bhsA/ycfR/com | *Phytobacter ursingii* | Pu-PT3 | | LAJJND_02209 | BAC0049\|bhsA/ycfR/comC\|sp\|P0AB40\|BHSA | 81.176 | 85 | 16 | 0 | 1 | 85 | 1 | 85 | 8.06e-48 | 142 | 100 | BAC0049\|bhsA/ycfR/comC\|sp\|P0AB40\|BHSA_ |
| 16004_chromosome | copA | *Phytobacter ursingii* | Pu-PT3 | | LAJJND_04074 | BAC0725\|copA\|sp\|Q59385\|COPA_ECOLI | 85.132 | 834 | 123 | 1 | 1 | 833 | 1 | 834 | 0 | 1402 | 100 | BAC0725\|copA\|sp\|Q59385\|COPA_ECOLI |
| 16004_chromosome | corA | *Phytobacter ursingii* | Pu-PT3 | | LAJJND_05148 | BAC0641\|corA\|sp\|P0A2R8\|CORA_SALTY | 95.253 | 316 | 15 | 0 | 1 | 316 | 1 | 316 | 0 | 616 | 100 | BAC0641\|corA\|sp\|P0A2R8\|CORA_SALTY |
| 16004_chromosome | corC | *Phytobacter ursingii* | Pu-PT3 | | LAJJND_03793 | BAC0088\|corC\|sp\|P0A2L3\|CORC_SALTY | 93.836 | 292 | 17 | 1 | 1 | 291 | 1 | 292 | 0 | 528 | 100 | BAC0088\|corC\|sp\|P0A2L3\|CORC_SALTY |
| 16004_chromosome | corD | *Phytobacter ursingii* | Pu-PT3 | | LAJJND_04591 | BAC0644\|corD\|sp\|Q56017\|APAG_SALTY | 85.6 | 125 | 18 | 0 | 1 | 125 | 1 | 125 | 1,25E-61 | 221 | 100 | BAC0644\|corD\|sp\|Q56017\|APAG_SALTY |
| 16004_chromosome | cpxA | *Phytobacter ursingii* | Pu-PT3 | | LAJJND_05264 | BAC0532\|cpxA\|tr\|C4WZK5\|C4WZK5_KLEPN | 94.311 | 457 | 26 | 0 | 1 | 457 | 1 | 457 | 0 | 819 | 100 | BAC0532\|cpxA\|tr\|C4WZK5\|C4WZK5_KLEPN |
| 16004_chromosome | cpxR | *Phytobacter ursingii* | Pu-PT3 | | LAJJND_05263 | BAC0533\|cpxR\|tr\|C4WZK6\|C4WZK6_KLEPN | 96.121 | 232 | 9 | 0 | 1 | 232 | 1 | 232 | 4.62e-155 | 425 | 100 | BAC0533\|cpxR\|tr\|C4WZK6\|C4WZK6_KLEPN |

| | | | | | | | | | | | | | | | | | | |
|---|---|---|---|---|---|---|---|---|---|---|---|---|---|---|---|---|---|---|
| 16004_chromosome | cueR/ybbI | *Phytobacter ursingii* | Pu-PT3 | | LAJJND_04065 | BAC0105\|cueR/ybbI\|sp\|P0A9G4\|CUER_ECO | 85.075 | 134 | 20 | 0 | 1 | 134 | 1 | 134 | 9,91E-72 | 244 | 96 | BAC0105\|cueR/ybbI\|sp\|P0A9G4\|CUER_ECO |
| 16004_chromosome | cutE/lnt | *Phytobacter ursingii* | Pu-PT3 | | LAJJND_03794 | BAC0115\|cutE/lnt\|sp\|P23930\|LNT_ECOLI | 83.757 | 511 | 83 | 0 | 1 | 511 | 1 | 511 | 0 | 885 | 99 | BAC0115\|cutE/lnt\|sp\|P23930\|LNT_ECOLI |
| 16004_chromosome | dsbA | *Phytobacter ursingii* | Pu-PT3 | | LAJJND_05329 | BAC0136\|dsbA\|sp\|P0AEG4\|DSBA_ECOLI | 81.25 | 208 | 38 | 1 | 1 | 207 | 1 | 208 | 5.04e-131 | 362 | 100 | BAC0136\|dsbA\|sp\|P0AEG4\|DSBA_ECOLI |
| 16004_chromosome | dsbB | *Phytobacter ursingii* | Pu-PT3 | | LAJJND_03282 | BAC0137\|dsbB\|sp\|P0A6M2\|DSBB_ECOLI | 81.818 | 176 | 32 | 0 | 1 | 176 | 1 | 176 | 1.14e-111 | 311 | 100 | BAC0137\|dsbB\|sp\|P0A6M2\|DSBB_ECOLI |
| 16004_chromosome | dsbC | *Phytobacter ursingii* | Pu-PT3 | | LAJJND_01043 | BAC0138\|dsbC\|sp\|P0AEG6\|DSBC_ECOLI | 81.435 | 237 | 43 | 1 | 1 | 237 | 1 | 236 | 4.6e-150 | 413 | 100 | BAC0138\|dsbC\|sp\|P0AEG6\|DSBC_ECOLI |
| 16004_chromosome | emmdR | *Phytobacter ursingii* | Pu-PT3 | | LAJJND_02015 | BAC0146\|emmdR\|tr\|D5CJ69\|D5CJ69_ENTC | 89.542 | 459 | 48 | 0 | 1 | 459 | 1 | 459 | 0 | 825 | 99 | BAC0146\|emmdR\|tr\|D5CJ69\|D5CJ69_ENTCC |
| 16004_chromosome | emrA | *Phytobacter ursingii* | Pu-PT3 | | LAJJND_01298 | BAC0147\|emrA\|sp\|P27303\|EMRA_ECOLI | 83.077 | 390 | 66 | 0 | 1 | 390 | 1 | 390 | 0 | 660 | 100 | BAC0147\|emrA\|sp\|P27303\|EMRA_ECOLI |
| 16004_chromosome | emrB | *Phytobacter ursingii* | Pu-PT3 | | LAJJND_01297 | BAC0148\|emrB\|sp\|P0AEJ0\|EMRB_ECOLI | 93.625 | 502 | 32 | 0 | 1 | 502 | 1 | 502 | 0 | 938 | 98 | BAC0148\|emrB\|sp\|P0AEJ0\|EMRB_ECOLI |
| 16004_chromosome | emrD | *Phytobacter ursingii* | Pu-PT3 | | LAJJND_00029 | BAC0149\|emrD\|sp\|P31442\|EMRD_ECOLI | 82.741 | 394 | 67 | 1 | 1 | 394 | 1 | 393 | 0 | 570 | 95 | BAC0149\|emrD\|sp\|P31442\|EMRD_ECOLI |
| 16004_chromosome | emrR | *Phytobacter ursingii* | Pu-PT3 | | LAJJND_01299 | BAC0559\|emrR\|sp\|P0ACR9\|MPRA_ECOLI | 90.857 | 175 | 16 | 0 | 1 | 175 | 1 | 175 | 4.55e-121 | 334 | 99 | BAC0559\|emrR\|sp\|P0ACR9\|MPRA_ECOLI |
| 16004_chromosome | fabI | *Phytobacter ursingii* | Pu-PT3 | | LAJJND_02923 | BAC0156\|fabI\|sp\|P0AEK4\|FABI_ECOLI | 93.893 | 262 | 16 | 0 | 1 | 262 | 1 | 262 | 0 | 510 | 100 | BAC0156\|fabI\|sp\|P0AEK4\|FABI_ECOLI |
| 16004_chromosome | fieF/yiip | *Phytobacter ursingii* | Pu-PT3 | | LAJJND_05261 | BAC0167\|fieF/yiip\|sp\|P69380\|FIEF_ECOLI | 87.671 | 292 | 36 | 0 | 1 | 292 | 1 | 292 | 0 | 516 | 99 | BAC0167\|fieF/yiip\|sp\|P69380\|FIEF_ECOLI |
| 16004_chromosome | glpF | *Phytobacter ursingii* | Pu-PT3 | | LAJJND_05248 | BAC0181\|glpF\|sp\|P0AER0\|GLPF_ECOLI | 89.362 | 282 | 29 | 1 | 1 | 282 | 1 | 281 | 0 | 515 | 100 | BAC0181\|glpF\|sp\|P0AER0\|GLPF_ECOLI |
| 16004_chromosome | ibpA | *Phytobacter ursingii* | Pu-PT3 | | LAJJND_00017 | BAC0194\|ibpA\|sp\|P0C054\|IBPA_ECOLI | 94.161 | 137 | 8 | 0 | 1 | 137 | 1 | 137 | 1.9e-95 | 266 | 100 | BAC0194\|ibpA\|sp\|P0C054\|IBPA_ECOLI |
| 16004_chromosome | ibpB | *Phytobacter ursingii* | Pu-PT3 | | LAJJND_00018 | BAC0195\|ibpB\|sp\|P0C058\|IBPB_ECOLI | 80.986 | 142 | 27 | 0 | 1 | 142 | 1 | 142 | 5,01E-70 | 243 | 100 | BAC0195\|ibpB\|sp\|P0C058\|IBPB_ECOLI |
| 16004_chromosome | iclR | *Phytobacter ursingii* | Pu-PT3 | | LAJJND_05052 | BAC0196\|iclR\|sp\|P16528\|ICLR_ECOLI | 87.591 | 274 | 34 | 0 | 1 | 274 | 1 | 274 | 0 | 496 | 99 | BAC0196\|iclR\|sp\|P16528\|ICLR_ECOLI |
| 16004_chromosome | kexD | *Phytobacter ursingii* | Pu-PT3 | | LAJJND_02478 | BAC0492\|kexD\|tr\|A6TA71\|A6TA71_KLEP7 | 86.21 | 1037 | 143 | 0 | 1 | 1037 | 1 | 1037 | 0 | 1832 | 99 | BAC0492\|kexD\|tr\|A6TA71\|A6TA71_KLEP7 |
| 16004_chromosome | kpnE | *Phytobacter ursingii* | Pu-PT3 | | LAJJND_02560 | BAC0476\|kpnE\|tr\|C4X7Z3\|C4X7Z3_KLEPN | 80.833 | 120 | 23 | 0 | 1 | 120 | 1 | 120 | 1,45E-48 | 187 | 100 | BAC0476\|kpnE\|tr\|C4X7Z3\|C4X7Z3_KLEPN |
| 16004_chromosome | kpnF | *Phytobacter ursingii* | Pu-PT3 | | LAJJND_02561 | BAC0477\|kpnF\|tr\|C4X7Z4\|C4X7Z4_KLEPN | 83.486 | 109 | 18 | 0 | 1 | 109 | 1 | 109 | 6.7e-62 | 179 | 100 | BAC0477\|kpnF\|tr\|C4X7Z4\|C4X7Z4_KLEPN |
| 16004_chromosome | kpnO | *Phytobacter ursingii* | Pu-PT3 | | LAJJND_01706 | BAC0529\|kpnO\|tr\|C4XBC3\|C4XBC3_KLEPN | 81.6 | 375 | 57 | 3 | 1 | 373 | 1 | 365 | 0 | 605 | 100 | BAC0529\|kpnO\|tr\|C4XBC3\|C4XBC3_KLEPN |
| 16004_chromosome | marA | *Phytobacter ursingii* | Pu-PT3 | | LAJJND_02639 | BAC0560\|marA\|sp\|P0ACH5\|MARA_ECOLI | 92.126 | 127 | 10 | 0 | 1 | 127 | 1 | 127 | 2,63E-71 | 245 | 100 | BAC0560\|marA\|sp\|P0ACH5\|MARA_ECOLI |
| 16004_chromosome | marR | *Phytobacter ursingii* | Pu-PT3 | | LAJJND_02640 | BAC0561\|marR\|sp\|P27245\|MARR_ECOLI | 87.5 | 144 | 18 | 0 | 11 | 154 | 1 | 144 | 5,68E-79 | 266 | 94 | BAC0561\|marR\|sp\|P27245\|MARR_ECOLI |
| 16004_chromosome | mdfA/cmr | *Phytobacter ursingii* | Pu-PT3 | | LAJJND_03603 | BAC0208\|mdfA/cmr\|sp\|P0AEY8\|MDFA_ECO | 86.308 | 409 | 56 | 0 | 1 | 409 | 1 | 409 | 0 | 713 | 99 | BAC0208\|mdfA/cmr\|sp\|P0AEY8\|MDFA_ECOL |
| 16004_chromosome | mdtB/yegN | *Phytobacter ursingii* | Pu-PT3 | | LAJJND_01886 | BAC0211\|mdtB/yegN\|sp\|P76398\|MDTB_ECO | 89.904 | 1040 | 105 | 0 | 1 | 1040 | 1 | 1040 | 0 | 1832 | 100 | BAC0211\|mdtB/yegN\|sp\|P76398\|MDTB_ECO |
| 16004_chromosome | mdtC/yegO | *Phytobacter ursingii* | Pu-PT3 | | LAJJND_01884 | BAC0212\|mdtC/yegO\|sp\|P76399\|MDTC_EC | 89.981 | 519 | 52 | 0 | 1 | 519 | 507 | 1025 | 0 | 962 | 100 | BAC0212\|mdtC/yegO\|sp\|P76399\|MDTC_ECO |
| 16004_chromosome | mdtC/yegO | *Phytobacter ursingii* | Pu-PT3 | | LAJJND_01885 | BAC0212\|mdtC/yegO\|sp\|P76399\|MDTC_EC | 90.782 | 499 | 46 | 0 | 1 | 499 | 1 | 499 | 0 | 864 | 96 | BAC0212\|mdtC/yegO\|sp\|P76399\|MDTC_ECO |
| 16004_chromosome | mdtG/yceE | *Phytobacter ursingii* | Pu-PT3 | | LAJJND_02147 | BAC0215\|mdtG/yceE\|sp\|P25744\|MDTG_EC | 84.577 | 402 | 59 | 1 | 2 | 403 | 5 | 403 | 0 | 660 | 98 | BAC0215\|mdtG/yceE\|sp\|P25744\|MDTG_ECO |
| 16004_chromosome | mdtK/ydhE | *Phytobacter ursingii* | Pu-PT3 | | LAJJND_02380 | BAC0218\|mdtK/ydhE\|sp\|P37340\|MDTK_ECO | 88.84 | 457 | 51 | 0 | 1 | 457 | 1 | 457 | 0 | 811 | 100 | BAC0218\|mdtK/ydhE\|sp\|P37340\|MDTK_ECO |
| 16004_chromosome | mgtA | *Phytobacter ursingii* | Pu-PT3 | | LAJJND_04808 | BAC0087\|mgtA\|sp\|P0ABB8\|ATMA_ECOLI | 85.683 | 901 | 126 | 1 | 1 | 901 | 1 | 898 | 0 | 1607 | 100 | BAC0087\|mgtA\|sp\|P0ABB8\|ATMA_ECOLI |
| 16004_chromosome | mntH/yfeP | *Phytobacter ursingii* | Pu-PT3 | | LAJJND_01552 | BAC0251\|mntH/yfeP\|sp\|P0A769\|MNTH_ECO | 89.563 | 412 | 43 | 0 | 1 | 412 | 1 | 412 | 0 | 728 | 100 | BAC0251\|mntH/yfeP\|sp\|P0A769\|MNTH_ECO |
| 16004_chromosome | mntP/yebN | *Phytobacter ursingii* | Pu-PT3 | | LAJJND_03308 | BAC0252\|mntP/yebN\|sp\|P76264\|MNTP_ECO | 84.409 | 186 | 29 | 0 | 1 | 186 | 1 | 186 | 3,61E-100 | 323 | 99 | BAC0252\|mntP/yebN\|sp\|P76264\|MNTP_ECO |
| 16004_chromosome | mntR | *Phytobacter ursingii* | Pu-PT3 | | LAJJND_03649 | BAC0253\|mntR\|sp\|P0A9F1\|MNTR_ECOLI | 88.235 | 153 | 17 | 1 | 1 | 152 | 1 | 153 | 2.04e-93 | 263 | 97 | BAC0253\|mntR\|sp\|P0A9F1\|MNTR_ECOLI |
| 16004_chromosome | modA | *Phytobacter ursingii* | Pu-PT3 | | LAJJND_03709 | BAC0609\|modA\|sp\|P37329\|MODA_ECOLI | 84.314 | 255 | 40 | 0 | 1 | 255 | 1 | 255 | 2,55E-145 | 443 | 99 | BAC0609\|modA\|sp\|P37329\|MODA_ECOLI |
| 16004_chromosome | modB | *Phytobacter ursingii* | Pu-PT3 | | LAJJND_03708 | BAC0610\|modB\|sp\|P0AF01\|MODB_ECOLI | 92.576 | 229 | 17 | 0 | 1 | 229 | 1 | 229 | 1,09E-125 | 391 | 100 | BAC0610\|modB\|sp\|P0AF01\|MODB_ECOLI |
| 16004_chromosome | modC | *Phytobacter ursingii* | Pu-PT3 | | LAJJND_03707 | BAC0611\|modC\|sp\|P09833\|MODC_ECOLI | 86.08 | 352 | 49 | 0 | 1 | 352 | 1 | 352 | 0 | 588 | 100 | BAC0611\|modC\|sp\|P09833\|MODC_ECOLI |
| 16004_chromosome | ncrA | *Phytobacter ursingii* | Pu-PT3 | | LAJJND_00777 | BAC0698\|ncrA\|tr\|Q1KLR2\|Q1KLR2_SERMA | 82.407 | 432 | 76 | 0 | 1 | 432 | 1 | 432 | 0 | 718 | 100 | BAC0698\|ncrA\|tr\|Q1KLR2\|Q1KLR2_SERMA |
| 16004_chromosome | ncrC | *Phytobacter ursingii* | Pu-PT3 | | LAJJND_00779 | BAC0265\|ncrC\|tr\|D5CKG5\|D5CKG5_ENTCC | 86.649 | 382 | 43 | 2 | 1 | 382 | 1 | 374 | 0 | 683 | 99 | BAC0265\|ncrC\|tr\|D5CKG5\|D5CKG5_ENTCC |
| 16004_chromosome | nfsA | *Phytobacter ursingii* | Pu-PT3 | | LAJJND_03588 | BAC0540\|nfsA\|sp\|P17117\|NFSA_ECOLI | 82.083 | 240 | 43 | 0 | 1 | 240 | 1 | 240 | 1,55E-129 | 402 | 100 | BAC0540\|nfsA\|sp\|P17117\|NFSA_ECOLI |
| 16004_chromosome | nikA | *Phytobacter ursingii* | Pu-PT3 | | LAJJND_00340 | BAC0270\|nikA\|sp\|P33590\|NIKA_ECOLI | 81.071 | 523 | 99 | 0 | 1 | 523 | 2 | 524 | 0 | 898 | 100 | BAC0270\|nikA\|sp\|P33590\|NIKA_ECOLI |
| 16004_chromosome | nikB | *Phytobacter ursingii* | Pu-PT3 | | LAJJND_00339 | BAC0271\|nikB\|sp\|P33591\|NIKB_ECOLI | 84.076 | 314 | 50 | 0 | 1 | 314 | 1 | 314 | 0 | 548 | 100 | BAC0271\|nikB\|sp\|P33591\|NIKB_ECOLI |
| 16004_chromosome | nikC | *Phytobacter ursingii* | Pu-PT3 | | LAJJND_00338 | BAC0272\|nikC\|sp\|P0AFA9\|NIKC_ECOLI | 85.199 | 277 | 41 | 0 | 1 | 277 | 1 | 277 | 9.89e-164 | 451 | 100 | BAC0272\|nikC\|sp\|P0AFA9\|NIKC_ECOLI |
| 16004_chromosome | nikR | *Phytobacter ursingii* | Pu-PT3 | | LAJJND_00335 | BAC0275\|nikR\|sp\|P0A6Z6\|NIKR_ECOLI | 84.848 | 132 | 20 | 0 | 1 | 132 | 1 | 132 | 7.17e-71 | 205 | 89 | BAC0275\|nikR\|sp\|P0A6Z6\|NIKR_ECOLI |
| 16004_chromosome | nirB | *Phytobacter ursingii* | Pu-PT3 | | LAJJND_00778 | BAC0277\|nirB\|tr\|Q6RUG2\|Q6RUG2_KLEOX | 85.393 | 89 | 13 | 0 | 1 | 89 | 1 | 89 | 6,43E-39 | 158 | 100 | BAC0277\|nirB\|tr\|Q6RUG2\|Q6RUG2_KLEOX |
| 16004_chromosome | oqxA | *Phytobacter ursingii* | Pu-PT3 | | LAJJND_03143 | BAC0294\|oqxA\|tr\|Q69HW3\|Q69HW3_ECOL | 91.304 | 391 | 34 | 0 | 1 | 391 | 1 | 391 | 0 | 694 | 100 | BAC0294\|oqxA\|tr\|Q69HW3\|Q69HW3_ECOLX |
| 16004_chromosome | oqxB | *Phytobacter ursingii* | Pu-PT3 | | LAJJND_03144 | BAC0295\|oqxB\|tr\|Q69HW2\|Q69HW2_ECOL | 97.143 | 1050 | 30 | 0 | 1 | 1050 | 1 | 1050 | 0 | 2064 | 100 | BAC0295\|oqxB\|tr\|Q69HW2\|Q69HW2_ECOLX |
| 16004_chromosome | ostA/lptD | *Phytobacter ursingii* | Pu-PT3 | | LAJJND_04587 | BAC0296\|ostA/lptD\|sp\|P31554\|LPTD_ECOLI | 82.143 | 784 | 136 | 3 | 9 | 788 | 1 | 784 | 0 | 1366 | 99 | BAC0296\|ostA/lptD\|sp\|P31554\|LPTD_ECOLI |
| 16004_chromosome | oxyRkp | *Phytobacter ursingii* | Pu-PT3 | | LAJJND_05216 | BAC0536\|oxyRkp\|tr\|C4WZN6\|C4WZN6_KLE | 97.705 | 305 | 7 | 0 | 1 | 305 | 1 | 305 | 0 | 611 | 100 | BAC0536\|oxyRkp\|tr\|C4WZN6\|C4WZN6_KLEP |
| 16004_chromosome | pcoA | *Phytobacter ursingii* | Pu-PT3 | | LAJJND_00935 | BAC0303\|pcoA\|sp\|Q47452\|PCOA_ECOLX | 100 | 605 | 0 | 0 | 1 | 605 | 1 | 605 | 0 | 1255 | 100 | BAC0303\|pcoA\|sp\|Q47452\|PCOA_ECOLX |
| 16004_chromosome | pcoB | *Phytobacter ursingii* | Pu-PT3 | | LAJJND_00936 | BAC0304\|pcoB\|sp\|Q47453\|PCOB_ECOLX | 100 | 296 | 0 | 0 | 3 | 298 | 1 | 296 | 0 | 609 | 99 | BAC0304\|pcoB\|sp\|Q47453\|PCOB_ECOLX |
| 16004_chromosome | pcoC | *Phytobacter ursingii* | Pu-PT3 | | LAJJND_00937 | BAC0305\|pcoC\|sp\|Q47454\|PCOC_ECOLX | 100 | 126 | 0 | 0 | 1 | 126 | 1 | 126 | 1,04E-75 | 256 | 100 | BAC0305\|pcoC\|sp\|Q47454\|PCOC_ECOLX |
| 16004_chromosome | pcoD | *Phytobacter ursingii* | Pu-PT3 | | LAJJND_00940 | BAC0306\|pcoD\|sp\|Q47455\|PCOD_ECOLX | 99.676 | 309 | 1 | 0 | 10 | 318 | 1 | 309 | 0 | 612 | 97 | BAC0306\|pcoD\|sp\|Q47455\|PCOD_ECOLX |
| 16004_chromosome | pcoE | *Phytobacter ursingii* | Pu-PT3 | | LAJJND_00943 | BAC0307\|pcoE\|sp\|Q47459\|PCOE_ECOLX | 90.972 | 144 | 13 | 0 | 1 | 144 | 1 | 144 | 1.94e-83 | 237 | 100 | BAC0307\|pcoE\|sp\|Q47459\|PCOE_ECOLX |
| 16004_chromosome | pcoR | *Phytobacter ursingii* | Pu-PT3 | | LAJJND_00941 | BAC0308\|pcoR\|sp\|Q47456\|PCOR_ECOLX | 99.558 | 226 | 1 | 0 | 1 | 226 | 1 | 226 | 4.31e-167 | 455 | 100 | BAC0308\|pcoR\|sp\|Q47456\|PCOR_ECOLX |
| 16004_chromosome | pcoS | *Phytobacter ursingii* | Pu-PT3 | | LAJJND_00942 | BAC0309\|pcoS\|sp\|Q47457\|PCOS_ECOLX | 98.712 | 466 | 6 | 0 | 1 | 466 | 1 | 466 | 0 | 945 | 100 | BAC0309\|pcoS\|sp\|Q47457\|PCOS_ECOLX |
| 16004_chromosome | phoB | *Phytobacter ursingii* | Pu-PT3 | | LAJJND_02225 | BAC0530\|phoB\|tr\|C4X6T6\|C4X6T6_KLEPN | 90.991 | 222 | 20 | 0 | 1 | 222 | 15 | 236 | 3,26E-136 | 417 | 99 | BAC0530\|phoB\|tr\|C4X6T6\|C4X6T6_KLEPN |
| 16004_chromosome | phoR | *Phytobacter ursingii* | Pu-PT3 | | LAJJND_02224 | BAC0531\|phoR\|tr\|C4X6T5\|C4X6T5_KLEPN | 81.381 | 478 | 88 | 1 | 1 | 477 | 5 | 482 | 0 | 827 | 99 | BAC0531\|phoR\|tr\|C4X6T5\|C4X6T5_KLEPN |
| 16004_chromosome | pitA | *Phytobacter ursingii* | Pu-PT3 | | LAJJND_00309 | BAC0312\|pitA\|sp\|P0AFJ7\|PITA_ECOLI | 85.972 | 499 | 69 | 1 | 1 | 498 | 1 | 499 | 0 | 848 | 100 | BAC0312\|pitA\|sp\|P0AFJ7\|PITA_ECOLI |
| 16004_chromosome | pstA | *Phytobacter ursingii* | Pu-PT3 | | LAJJND_05370 | BAC0315\|pstA\|sp\|P07654\|PSTA_ECOLI | 91.186 | 295 | 26 | 0 | 1 | 295 | 1 | 295 | 0 | 541 | 100 | BAC0315\|pstA\|sp\|P07654\|PSTA_ECOLI |
| 16004_chromosome | pstB | *Phytobacter ursingii* | Pu-PT3 | | LAJJND_05371 | BAC0316\|pstB\|sp\|P0AAH0\|PSTB_ECOLI | 97.276 | 257 | 7 | 0 | 1 | 257 | 1 | 257 | 0 | 526 | 100 | BAC0316\|pstB\|sp\|P0AAH0\|PSTB_ECOLI |
| 16004_chromosome | pstC | *Phytobacter ursingii* | Pu-PT3 | | LAJJND_05369 | BAC0317\|pstC\|sp\|P0AGH8\|PSTC_ECOLI | 94.671 | 319 | 17 | 0 | 1 | 319 | 1 | 319 | 0 | 593 | 100 | BAC0317\|pstC\|sp\|P0AGH8\|PSTC_ECOLI |
| 16004_chromosome | pstS | *Phytobacter ursingii* | Pu-PT3 | | LAJJND_05368 | BAC0318\|pstS\|sp\|P0AG82\|PSTS_ECOLI | 87.861 | 346 | 42 | 0 | 1 | 346 | 1 | 346 | 0 | 602 | 100 | BAC0318\|pstS\|sp\|P0AG82\|PSTS_ECOLI |
| 16004_chromosome | rcnR/yohL | *Phytobacter ursingii* | Pu-PT3 | | LAJJND_01420 | BAC0332\|rcnR/yohL\|sp\|P64530\|RCNR_ECO | 87.778 | 90 | 11 | 0 | 1 | 90 | 1 | 90 | 2,35E-39 | 161 | 100 | BAC0332\|rcnR/yohL\|sp\|P64530\|RCNR_ECOL |
| 16004_chromosome | robA | *Phytobacter ursingii* | Pu-PT3 | | LAJJND_04650 | BAC0334\|robA\|sp\|P0ACI0\|ROB_ECOLI | 82.007 | 289 | 52 | 0 | 1 | 289 | 1 | 289 | 0 | 498 | 100 | BAC0334\|robA\|sp\|P0ACI0\|ROB_ECOLI |
| 16004_chromosome | rpoS | *Phytobacter ursingii* | Pu-PT3 | | LAJJND_01201 | BAC0335\|rpoS\|sp\|P35540\|RPOS_SHIFL | 98.788 | 330 | 4 | 0 | 1 | 330 | 1 | 330 | 0 | 652 | 100 | BAC0335\|rpoS\|sp\|P35540\|RPOS_SHIFL |
| 16004_chromosome | silA | *Phytobacter ursingii* | Pu-PT3 | | LAJJND_00928 | BAC0341\|silA\|sp\|Q9ZHC9\|SILA_SALTM | 99.237 | 1048 | 8 | 0 | 1 | 1048 | 1 | 1048 | 0 | 2105 | 100 | BAC0341\|silA\|sp\|Q9ZHC9\|SILA_SALTM |
| 16004_chromosome | silB | *Phytobacter ursingii* | Pu-PT3 | | LAJJND_00927 | BAC0342\|silB\|sp\|Q9ZHD0\|SILB_SALTM | 96.279 | 430 | 16 | 0 | 1 | 430 | 1 | 430 | 0 | 858 | 100 | BAC0342\|silB\|sp\|Q9ZHD0\|SILB_SALTM |
| 16004_chromosome | silC | *Phytobacter ursingii* | Pu-PT3 | | LAJJND_00925 | BAC0343\|silC\|sp\|Q9ZHD2\|SILC_SALTM | 96.746 | 461 | 15 | 0 | 1 | 461 | 1 | 461 | 0 | 908 | 100 | BAC0343\|silC\|sp\|Q9ZHD2\|SILC_SALTM |
| 16004_chromosome | silE | *Phytobacter ursingii* | Pu-PT3 | | LAJJND_00922 | BAC0344\|silE\|sp\|Q9Z4N3\|SILE_SALTM | 80.42 | 143 | 28 | 0 | 1 | 143 | 1 | 143 | 1.19e-84 | 239 | 100 | BAC0344\|silE\|sp\|Q9Z4N3\|SILE_SALTM |
| 16004_chromosome | silF | *Phytobacter ursingii* | Pu-PT3 | | LAJJND_00926 | tr\|R4WBT7\|R4WBT7_KLEPN | 97.436 | 117 | 3 | 0 | 1 | 117 | 1 | 117 | 1.37e-82 | 232 | 100 | tr\|R4WBT7\|R4WBT7_KLEPN |
| 16004_chromosome | silP | *Phytobacter ursingii* | Pu-PT3 | | LAJJND_00930 | BAC0346\|silP\|sp\|Q9ZHC7\|SILP_SALTM | 98.28 | 814 | 13 | 1 | 1 | 813 | 11 | 824 | 0 | 1628 | 100 | BAC0346\|silP\|sp\|Q9ZHC7\|SILP_SALTM |
| 16004_chromosome | silR | *Phytobacter ursingii* | Pu-PT3 | | LAJJND_00924 | BAC0347\|silR\|sp\|Q9ZHD3\|SILR_SALTM | 92.982 | 228 | 14 | 2 | 1 | 226 | 1 | 228 | 1,07E-136 | 419 | 100 | BAC0347\|silR\|sp\|Q9ZHD3\|SILR_SALTM |
| 16004_chromosome | silS | *Phytobacter ursingii* | Pu-PT3 | | LAJJND_00923 | BAC0348\|silS\|sp\|Q9ZHD4\|SILS_SALTM | 92.915 | 494 | 31 | 3 | 1 | 490 | 1 | 494 | 0 | 923 | 99 | BAC0348\|silS\|sp\|Q9ZHD4\|SILS_SALTM |
| 16004_chromosome | smdA | *Phytobacter ursingii* | Pu-PT3 | | LAJJND_04131 | BAC0353\|smdA\|tr\|A7VN01\|A7VN01_SERMA | 81.431 | 587 | 109 | 0 | 1 | 587 | 1 | 587 | 0 | 953 | 100 | BAC0353\|smdA\|tr\|A7VN01\|A7VN01_SERMA |
| 16004_chromosome | sodA | *Phytobacter ursingii* | Pu-PT3 | | LAJJND_05268 | BAC0368\|sodA\|sp\|P00448\|SODM_ECOLI | 97.087 | 206 | 6 | 0 | 1 | 206 | 1 | 206 | 1,32E-136 | 417 | 100 | BAC0368\|sodA\|sp\|P00448\|SODM_ECOLI |
| 16004_chromosome | sodB | *Phytobacter ursingii* | Pu-PT3 | | LAJJND_02393 | BAC0707\|sodB\|sp\|P0AGD3\|SODF_ECOLI | 90.674 | 193 | 18 | 0 | 1 | 193 | 1 | 193 | 4.61e-133 | 366 | 100 | BAC0707\|sodB\|sp\|P0AGD3\|SODF_ECOLI |
| 16004_chromosome | soxR | *Phytobacter ursingii* | Pu-PT3 | | LAJJND_04985 | BAC0370\|soxR\|sp\|P0ACS2\|SOXR_ECOLI | 90.132 | 152 | 15 | 0 | 1 | 152 | 1 | 152 | 3.24e-102 | 285 | 100 | BAC0370\|soxR\|sp\|P0ACS2\|SOXR_ECOLI |
| 16004_chromosome | soxS | *Phytobacter ursingii* | Pu-PT3 | | LAJJND_04986 | BAC0371\|soxS\|sp\|P0A9E2\|SOXS_ECOLI | 90.476 | 105 | 10 | 0 | 1 | 105 | 1 | 105 | 4.9e-69 | 197 | 98 | BAC0371\|soxS\|sp\|P0A9E2\|SOXS_ECOLI |
| 16004_chromosome | sugE | *Phytobacter ursingii* | Pu-PT3 | | LAJJND_04928 | BAC0378\|sugE\|sp\|P69937\|SUGE_ECOLI | 87.5 | 104 | 13 | 0 | 1 | 104 | 1 | 104 | 2.53e-59 | 172 | 99 | BAC0378\|sugE\|sp\|P69937\|SUGE_ECOLI |
| 16004_chromosome | tolC | *Phytobacter ursingii* | Pu-PT3 | | LAJJND_00824 | BAC0393\|tolC\|sp\|P02930\|TOLC_ECOLI | 86.57 | 484 | 61 | 2 | 1 | 480 | 1 | 484 | 0 | 822 | 99 | BAC0393\|tolC\|sp\|P02930\|TOLC_ECOLI |
| 16004_chromosome | ychH | *Phytobacter ursingii* | Pu-PT3 | | LAJJND_03019 | BAC0434\|ychH\|sp\|P0AB49\|YCHH_ECOLI | 86.957 | 92 | 11 | 1 | 1 | 91 | 1 | 92 | 1,89E-30 | 139 | 100 | BAC0434\|ychH\|sp\|P0AB49\|YCHH_ECOLI |
| 16004_chromosome | yieF | *Phytobacter ursingii* | Pu-PT3 | | LAJJND_05378 | BAC0541\|yieF\|sp\|P0AGE6\|YIEF_ECOLI | 83.422 | 187 | 31 | 0 | 1 | 187 | 1 | 187 | 8,88E-103 | 327 | 99 | BAC0541\|yieF\|sp\|P0AGE6\|YIEF_ECOLI |
| 16004_chromosome | zntR/yhdM | *Phytobacter ursingii* | Pu-PT3 | | LAJJND_00523 | BAC0462\|zntR/yhdM\|sp\|P0ACS5\|ZNTR_EC | 86.429 | 140 | 19 | 0 | 1 | 140 | 1 | 140 | 8.27e-91 | 255 | 99 | BAC0462\|zntR/yhdM\|sp\|P0ACS5\|ZNTR_ECO |
| 16004_chromosome | znuB/yebI | *Phytobacter ursingii* | Pu-PT3 | | LAJJND_03350 | BAC0464\|znuB/yebI\|sp\|P39832\|ZNUB_ECO | 92.337 | 261 | 20 | 0 | 1 | 261 | 1 | 261 | 7,69E-158 | 475 | 100 | BAC0464\|znuB/yebI\|sp\|P39832\|ZNUB_ECOL |
| 16004_chromosome | znuC/yebM | *Phytobacter ursingii* | Pu-PT3 | | LAJJND_03349 | BAC0465\|znuC/yebM\|sp\|P0A9X1\|ZNUC_EC | 88.4 | 250 | 29 | 0 | 1 | 250 | 1 | 250 | 4,37E-149 | 449 | 99 | BAC0465\|znuC/yebM\|sp\|P0A9X1\|ZNUC_ECO |
| 16004_chromosome | zraR/hydH | *Phytobacter ursingii* | Pu-PT3 | | LAJJND_05067 | BAC0467\|zraR/hydH\|sp\|P14375\|ZRAR_ECO | 83.088 | 136 | 19 | 2 | 1 | 135 | 309 | 441 | 1.48e-73 | 221 | 100 | BAC0467\|zraR/hydH\|sp\|P14375\|ZRAR_ECOL |
| 16004_chromosome | zraR/hydH | *Phytobacter ursingii* | Pu-PT3 | | LAJJND_05068 | BAC0467\|zraR/hydH\|sp\|P14375\|ZRAR_ECO | 81.605 | 299 | 55 | 0 | 1 | 299 | 1 | 299 | 3,13E-164 | 500 | 100 | BAC0467\|zraR/hydH\|sp\|P14375\|ZRAR_ECOL |
| 16004_chromosome | zupT/ygiE | *Phytobacter ursingii* | Pu-PT3 | | LAJJND_00820 | BAC0469\|zupT/ygiE\|sp\|P0A8H3\|ZUPT_ECO | 88.803 | 259 | 27 | 1 | 1 | 259 | 1 | 257 | 9,10E-142 | 431 | 100 | BAC0469\|zupT/ygiE\|sp\|P0A8H3\|ZUPT_ECOL |
| 16004_chromosome | zur/yjbK | *Phytobacter ursingii* | Pu-PT3 | | LAJJND_05003 | BAC0470\|zur/yjbK\|sp\|P0AC51\|ZUR_ECOLI | 88.304 | 171 | 20 | 0 | 1 | 171 | 1 | 171 | 1.9e-114 | 317 | 100 | BAC0470\|zur/yjbK\|sp\|P0AC51\|ZUR_ECOLI |
| 16004_plasmid_AA831 | merA | *Phytobacter ursingii* | Pu-PT3 | 31 | ONFCPN_0064 | sp\|Q51772\|MERA_PSEFL | 99.635 | 548 | 2 | 0 | 1 | 548 | 1 | 548 | 0 | 1105 | 100 | sp\|Q51772\|MERA_PSEFL |
| 16004_plasmid_AA831 | merD | *Phytobacter ursingii* | Pu-PT3 | 31 | ONFCPN_0065 | BAC0666\|merD\|tr\|O66018\|O66018_PSEST | 98.347 | 121 | 2 | 0 | 1 | 121 | 1 | 121 | 8.27e-83 | 233 | 100 | BAC0666\|merD\|tr\|O66018\|O66018_PSEST |
| 16004_plasmid_AA831 | merE | *Phytobacter ursingii* | Pu-PT3 | 31 | ONFCPN_0066 | BAC0672\|merE\|tr\|Q79BE4\|Q79BE4_PSEST | 100 | 78 | 0 | 0 | 1 | 78 | 1 | 78 | 3,10E-38 | 157 | 100 | BAC0672\|merE\|tr\|Q79BE4\|Q79BE4_PSEST |

| | | | | | | | | | | | | | | | | | | |
|---|---|---|---|---|---|---|---|---|---|---|---|---|---|---|---|---|---|---|
| 16004_plasmid_AA831 | merF | *Phytobacter ursingii* | Pu-PT3 | 31 | ONFCPN_0063 | BAC0228\|merF\|tr\|Q2QCN0\|Q2QCN0_9PSED | 100 | 81 | 0 | 0 | 1 | 81 | 1 | 81 | 8,24E-40 | 159 | 100 | BAC0228\|merF\|tr\|Q2QCN0\|Q2QCN0_9PSED |
| 16004_plasmid_AA831 | merP | *Phytobacter ursingii* | Pu-PT3 | 31 | ONFCPN_0062 | sp\|Q51770\|MERP_PSEFL | 100 | 91 | 0 | 0 | 1 | 91 | 1 | 91 | 4.01e-62 | 179 | 100 | sp\|Q51770\|MERP_PSEFL |
| 16004_plasmid_AA831 | merR2 | *Phytobacter ursingii* | Pu-PT3 | 31 | ONFCPN_0060 | BAC0688\|merR2\|tr\|Q79B70\|Q79B70_PSEST | 94.444 | 144 | 8 | 0 | 1 | 144 | 1 | 144 | 1,18E-85 | 283 | 100 | BAC0688\|merR2\|tr\|Q79B70\|Q79B70_PSEST |
| 16004_plasmid_AA831 | merT | *Phytobacter ursingii* | Pu-PT3 | 31 | ONFCPN_0061 | sp\|Q51769\|MERT_PSEFL | 99.138 | 116 | 1 | 0 | 1 | 116 | 1 | 116 | 4,95E-63 | 223 | 100 | sp\|Q51769\|MERT_PSEFL |
| 16158_plasmid_0 | arsA | *Phytobacter ursingii* | Pu-PT4b | 4 | PLBHPI_0177 | BAC0030\|arsA\|sp\|P52145\|ARSA2_ECOLX | 99.142 | 583 | 5 | 0 | 1 | 583 | 1 | 583 | 0 | 1181 | 100 | BAC0030\|arsA\|sp\|P52145\|ARSA2_ECOLX |
| 16158_plasmid_0 | arsB | *Phytobacter ursingii* | Pu-PT4b | 4 | PLBHPI_0178 | BAC0576\|arsB\|sp\|P52146\|ARSB2_ECOLX | 99.534 | 429 | 2 | 0 | 1 | 429 | 1 | 429 | 0 | 822 | 100 | BAC0576\|arsB\|sp\|P52146\|ARSB2_ECOLX |
| 16158_plasmid_0 | arsC | *Phytobacter ursingii* | Pu-PT4b | 4 | PLBHPI_0179 | BAC0583\|arsC\|sp\|P52147\|ARSC2_ECOLX | 99.291 | 141 | 1 | 0 | 1 | 141 | 1 | 141 | 1.43e-102 | 285 | 100 | BAC0583\|arsC\|sp\|P52147\|ARSC2_ECOLX |
| 16158_plasmid_0 | arsD | *Phytobacter ursingii* | Pu-PT4b | 4 | PLBHPI_0176 | BAC0587\|arsD\|sp\|P52148\|ARSD2_ECOLX | 98.333 | 120 | 2 | 0 | 1 | 120 | 1 | 120 | 1,76E-71 | 245 | 100 | BAC0587\|arsD\|sp\|P52148\|ARSD2_ECOLX |
| 16158_plasmid_0 | arsR | *Phytobacter ursingii* | Pu-PT4b | 4 | PLBHPI_0175 | BAC0591\|arsR\|sp\|P52144\|ARSR2_ECOLX | 100 | 117 | 0 | 0 | 1 | 117 | 1 | 117 | 2.09e-84 | 237 | 100 | BAC0591\|arsR\|sp\|P52144\|ARSR2_ECOLX |
| 16158_plasmid_0 | merA | *Phytobacter ursingii* | Pu-PT4b | 4 | PLBHPI_0061 | sp\|P94702\|MERA_ENTAG | 99.643 | 561 | 2 | 0 | 1 | 561 | 1 | 561 | 0 | 1133 | 100 | sp\|P94702\|MERA_ENTAG |
| 16158_plasmid_0 | merC | *Phytobacter ursingii* | Pu-PT4b | 4 | PLBHPI_0060 | BAC0664\|merC\|tr\|O66048\|O66048_PSEST | 80.142 | 141 | 28 | 0 | 1 | 141 | 1 | 141 | 2,01E-63 | 226 | 100 | BAC0664\|merC\|tr\|O66048\|O66048_PSEST |
| 16158_plasmid_0 | merD | *Phytobacter ursingii* | Pu-PT4b | 4 | PLBHPI_0062 | sp\|P0A2Q7\|MERD_ENTAG | 100 | 121 | 0 | 0 | 1 | 121 | 1 | 121 | 1.72e-83 | 235 | 100 | sp\|P0A2Q7\|MERD_ENTAG |
| 16158_plasmid_0 | merE | *Phytobacter ursingii* | Pu-PT4b | 4 | PLBHPI_0063 | BAC0672\|merE\|tr\|Q79BE4\|Q79BE4_PSEST | 96.154 | 78 | 3 | 0 | 1 | 78 | 1 | 78 | 2,00E-51 | 150 | 100 | BAC0672\|merE\|tr\|Q79BE4\|Q79BE4_PSEST |
| 16158_plasmid_0 | merP | *Phytobacter ursingii* | Pu-PT4b | 4 | PLBHPI_0059 | sp\|P0A218\|MERP_ENTCL | 100 | 91 | 0 | 0 | 1 | 91 | 1 | 91 | 9,90E-49 | 182 | 100 | sp\|P0A218\|MERP_ENTCL |
| 16158_plasmid_0 | merR | *Phytobacter ursingii* | Pu-PT4b | 4 | PLBHPI_0057 | BAC0689\|merR\|tr\|Q934S8\|Q934S8_THIFE | 88.742 | 151 | 17 | 0 | 1 | 151 | 1 | 151 | 1.76e-98 | 275 | 100 | BAC0689\|merR\|tr\|Q934S8\|Q934S8_THIFE |
| 16158_plasmid_0 | merT | *Phytobacter ursingii* | Pu-PT4b | 4 | PLBHPI_0058 | sp\|P94700\|MERT_ENTAG | 100 | 120 | 0 | 0 | 2 | 121 | 7 | 126 | 2.75e-84 | 237 | 99 | sp\|P94700\|MERT_ENTAG |
| 16158_plasmid_0 | pcoA | *Phytobacter ursingii* | Pu-PT4b | 4 | PLBHPI_0151 | BAC0303\|pcoA\|sp\|Q47452\|PCOA_ECOLX | 100 | 605 | 0 | 0 | 1 | 605 | 1 | 605 | 0 | 1255 | 100 | BAC0303\|pcoA\|sp\|Q47452\|PCOA_ECOLX |
| 16158_plasmid_0 | pcoB | *Phytobacter ursingii* | Pu-PT4b | 4 | PLBHPI_0150 | BAC0304\|pcoB\|sp\|Q47453\|PCOB_ECOLX | 99.662 | 296 | 1 | 0 | 3 | 298 | 1 | 296 | 0 | 608 | 99 | BAC0304\|pcoB\|sp\|Q47453\|PCOB_ECOLX |
| 16158_plasmid_0 | pcoC | *Phytobacter ursingii* | Pu-PT4b | 4 | PLBHPI_0149 | BAC0305\|pcoC\|sp\|Q47454\|PCOC_ECOLX | 100 | 126 | 0 | 0 | 1 | 126 | 1 | 126 | 1,04E-75 | 256 | 100 | BAC0305\|pcoC\|sp\|Q47454\|PCOC_ECOLX |
| 16158_plasmid_0 | pcoD | *Phytobacter ursingii* | Pu-PT4b | 4 | PLBHPI_0148 | BAC0306\|pcoD\|sp\|Q47455\|PCOD_ECOLX | 100 | 309 | 0 | 0 | 1 | 309 | 1 | 309 | 0 | 612 | 100 | BAC0306\|pcoD\|sp\|Q47455\|PCOD_ECOLX |
| 16158_plasmid_0 | pcoE | *Phytobacter ursingii* | Pu-PT4b | 4 | PLBHPI_0145 | BAC0307\|pcoE\|sp\|Q47459\|PCOE_ECOLX | 90.972 | 144 | 13 | 0 | 1 | 144 | 1 | 144 | 1.94e-83 | 237 | 100 | BAC0307\|pcoE\|sp\|Q47459\|PCOE_ECOLX |
| 16158_plasmid_0 | pcoR | *Phytobacter ursingii* | Pu-PT4b | 4 | PLBHPI_0147 | BAC0308\|pcoR\|sp\|Q47456\|PCOR_ECOLX | 100 | 226 | 0 | 0 | 1 | 226 | 1 | 226 | 6,75E-153 | 457 | 100 | BAC0308\|pcoR\|sp\|Q47456\|PCOR_ECOLX |
| 16158_plasmid_0 | pcoS | *Phytobacter ursingii* | Pu-PT4b | 4 | PLBHPI_0146 | BAC0309\|pcoS\|sp\|Q47457\|PCOS_ECOLX | 98.712 | 466 | 6 | 0 | 1 | 466 | 1 | 466 | 0 | 945 | 100 | BAC0309\|pcoS\|sp\|Q47457\|PCOS_ECOLX |
| 16158_plasmid_0 | silA | *Phytobacter ursingii* | Pu-PT4b | 4 | PLBHPI_0158 | BAC0341\|silA\|sp\|Q9ZHC9\|SILA_SALTM | 99.141 | 1048 | 9 | 0 | 1 | 1048 | 1 | 1048 | 0 | 2103 | 100 | BAC0341\|silA\|sp\|Q9ZHC9\|SILA_SALTM |
| 16158_plasmid_0 | silB | *Phytobacter ursingii* | Pu-PT4b | 4 | PLBHPI_0159 | BAC0342\|silB\|sp\|Q9ZHD0\|SILB_SALTM | 96.047 | 430 | 17 | 0 | 1 | 430 | 1 | 430 | 0 | 857 | 100 | BAC0342\|silB\|sp\|Q9ZHD0\|SILB_SALTM |
| 16158_plasmid_0 | silC | *Phytobacter ursingii* | Pu-PT4b | 4 | PLBHPI_0161 | BAC0343\|silC\|sp\|Q9ZHD2\|SILC_SALTM | 96.746 | 461 | 15 | 0 | 1 | 461 | 1 | 461 | 0 | 908 | 100 | BAC0343\|silC\|sp\|Q9ZHD2\|SILC_SALTM |
| 16158_plasmid_0 | silE | *Phytobacter ursingii* | Pu-PT4b | 4 | PLBHPI_0164 | BAC0344\|silE\|sp\|Q9Z4N3\|SILE_SALTM | 86.014 | 143 | 20 | 0 | 1 | 143 | 1 | 143 | 3,92E-72 | 248 | 100 | BAC0344\|silE\|sp\|Q9Z4N3\|SILE_SALTM |
| 16158_plasmid_0 | silF | *Phytobacter ursingii* | Pu-PT4b | 4 | PLBHPI_0160 | tr\|R4WBT7\|R4WBT7_KLEPN | 97.436 | 117 | 3 | 0 | 1 | 117 | 1 | 117 | 1.37e-82 | 232 | 100 | tr\|R4WBT7\|R4WBT7_KLEPN |
| 16158_plasmid_0 | silP | *Phytobacter ursingii* | Pu-PT4b | 4 | PLBHPI_0156 | BAC0346\|silP\|sp\|Q9ZHC7\|SILP_SALTM | 98.403 | 814 | 12 | 1 | 1 | 813 | 11 | 824 | 0 | 1629 | 100 | BAC0346\|silP\|sp\|Q9ZHC7\|SILP_SALTM |
| 16158_plasmid_0 | silR | *Phytobacter ursingii* | Pu-PT4b | 4 | PLBHPI_0162 | BAC0347\|silR\|sp\|Q9ZHD3\|SILR_SALTM | 92.982 | 228 | 14 | 2 | 1 | 226 | 1 | 228 | 1,07E-136 | 419 | 100 | BAC0347\|silR\|sp\|Q9ZHD3\|SILR_SALTM |
| 16158_plasmid_0 | silS | *Phytobacter ursingii* | Pu-PT4b | 4 | PLBHPI_0163 | BAC0348\|silS\|sp\|Q9ZHD4\|SILS_SALTM | 91.498 | 494 | 38 | 3 | 1 | 490 | 1 | 494 | 0 | 907 | 99 | BAC0348\|silS\|sp\|Q9ZHD4\|SILS_SALTM |
| 16158_chromosome | acrA | *Phytobacter ursingii* | Pu-PT4b | | EGGCND_04628 | BAC0005\|acrA\|sp\|P0AE06\|ACRA_ECOLI | 84.962 | 399 | 58 | 1 | 1 | 399 | 1 | 397 | 0 | 650 | 100 | BAC0005\|acrA\|sp\|P0AE06\|ACRA_ECOLI |
| 16158_chromosome | acrB | *Phytobacter ursingii* | Pu-PT4b | | EGGCND_04629 | BAC0006\|acrB\|sp\|P31224\|ACRB_ECOLI | 89.418 | 1049 | 111 | 0 | 1 | 1049 | 1 | 1049 | 0 | 1913 | 100 | BAC0006\|acrB\|sp\|P31224\|ACRB_ECOLI |
| 16158_chromosome | acrD | *Phytobacter ursingii* | Pu-PT4b | | EGGCND_00741 | BAC0563\|acrD\|tr\|Q8ZN77\|Q8ZN77_SALTY | 90.531 | 1035 | 98 | 0 | 1 | 1035 | 1 | 1035 | 0 | 1940 | 99 | BAC0563\|acrD\|tr\|Q8ZN77\|Q8ZN77_SALTY |
| 16158_chromosome | actP/yjcG | *Phytobacter ursingii* | Pu-PT4b | | EGGCND_02662 | BAC0564\|actP/yjcG\|sp\|P32705\|ACTP_ECOL | 91.075 | 549 | 49 | 0 | 1 | 549 | 1 | 549 | 0 | 1011 | 100 | BAC0564\|actP/yjcG\|sp\|P32705\|ACTP_ECOLI |
| 16158_chromosome | baeR | *Phytobacter ursingii* | Pu-PT4b | | EGGCND_02201 | BAC0039\|baeR\|sp\|P69228\|BAER_ECOLI | 93.333 | 240 | 16 | 0 | 1 | 240 | 1 | 240 | 1,82E-151 | 457 | 100 | BAC0039\|baeR\|sp\|P69228\|BAER_ECOLI |
| 16158_chromosome | bcr | *Phytobacter ursingii* | Pu-PT4b | | EGGCND_00929 | BAC0041\|bcr\|sp\|P28246\|BCR_ECOLI | 86.364 | 396 | 54 | 0 | 1 | 396 | 1 | 396 | 0 | 663 | 99 | BAC0041\|bcr\|sp\|P28246\|BCR_ECOLI |
| 16158_chromosome | bhsA/ycfR/com | *Phytobacter ursingii* | Pu-PT4b | | EGGCND_02717 | BAC0049\|bhsA/ycfR/comC\|sp\|P0AB40\|BHSA | 81.176 | 85 | 16 | 0 | 1 | 85 | 1 | 85 | 8.06e-48 | 142 | 100 | BAC0049\|bhsA/ycfR/comC\|sp\|P0AB40\|BHSA_ |
| 16158_chromosome | copA | *Phytobacter ursingii* | Pu-PT4b | | EGGCND_01530 | BAC0725\|copA\|sp\|Q59385\|COPA_ECOLI | 84.892 | 834 | 125 | 1 | 1 | 833 | 1 | 834 | 0 | 1397 | 100 | BAC0725\|copA\|sp\|Q59385\|COPA_ECOLI |
| 16158_chromosome | corA | *Phytobacter ursingii* | Pu-PT4b | | EGGCND_01086 | BAC0641\|corA\|sp\|P0A2R8\|CORA_SALTY | 95.253 | 316 | 15 | 0 | 1 | 316 | 1 | 316 | 0 | 616 | 100 | BAC0641\|corA\|sp\|P0A2R8\|CORA_SALTY |
| 16158_chromosome | corC | *Phytobacter ursingii* | Pu-PT4b | | EGGCND_04165 | BAC0088\|corC\|sp\|P0A2L3\|CORC_SALTY | 94.178 | 292 | 16 | 1 | 1 | 291 | 1 | 292 | 0 | 529 | 100 | BAC0088\|corC\|sp\|P0A2L3\|CORC_SALTY |
| 16158_chromosome | corD | *Phytobacter ursingii* | Pu-PT4b | | EGGCND_04401 | BAC0644\|corD\|sp\|Q56017\|APAG_SALTY | 85.6 | 125 | 18 | 0 | 1 | 125 | 1 | 125 | 1,25E-61 | 221 | 100 | BAC0644\|corD\|sp\|Q56017\|APAG_SALTY |
| 16158_chromosome | cpxA | *Phytobacter ursingii* | Pu-PT4b | | EGGCND_01391 | BAC0532\|cpxA\|tr\|C4WZK5\|C4WZK5_KLEPN | 94.092 | 457 | 27 | 0 | 1 | 457 | 1 | 457 | 0 | 817 | 100 | BAC0532\|cpxA\|tr\|C4WZK5\|C4WZK5_KLEPN |
| 16158_chromosome | cpxR | *Phytobacter ursingii* | Pu-PT4b | | EGGCND_01392 | BAC0533\|cpxR\|tr\|C4WZK6\|C4WZK6_KLEPN | 96.121 | 232 | 9 | 0 | 1 | 232 | 1 | 232 | 4.62e-155 | 425 | 100 | BAC0533\|cpxR\|tr\|C4WZK6\|C4WZK6_KLEPN |
| 16158_chromosome | cueR/ybbI | *Phytobacter ursingii* | Pu-PT4b | | EGGCND_01531 | BAC0105\|cueR/ybbI\|sp\|P0A9G4\|CUER_ECO | 85.075 | 134 | 20 | 0 | 1 | 134 | 1 | 134 | 9,91E-72 | 244 | 96 | BAC0105\|cueR/ybbI\|sp\|P0A9G4\|CUER_ECOL |
| 16158_chromosome | cutE/lnt | *Phytobacter ursingii* | Pu-PT4b | | EGGCND_04164 | BAC0115\|cutE/lnt\|sp\|P23930\|LNT_ECOLI | 83.953 | 511 | 82 | 0 | 1 | 511 | 1 | 511 | 0 | 886 | 99 | BAC0115\|cutE/lnt\|sp\|P23930\|LNT_ECOLI |
| 16158_chromosome | dsbA | *Phytobacter ursingii* | Pu-PT4b | | EGGCND_01326 | BAC0136\|dsbA\|sp\|P0AEG4\|DSBA_ECOLI | 81.25 | 208 | 38 | 1 | 1 | 207 | 1 | 208 | 5.45e-131 | 362 | 100 | BAC0136\|dsbA\|sp\|P0AEG4\|DSBA_ECOLI |
| 16158_chromosome | dsbB | *Phytobacter ursingii* | Pu-PT4b | | EGGCND_04963 | BAC0137\|dsbB\|sp\|P0A6M2\|DSBB_ECOLI | 81.818 | 176 | 32 | 0 | 1 | 176 | 1 | 176 | 2.84e-111 | 310 | 100 | BAC0137\|dsbB\|sp\|P0A6M2\|DSBB_ECOLI |
| 16158_chromosome | dsbC | *Phytobacter ursingii* | Pu-PT4b | | EGGCND_02993 | BAC0138\|dsbC\|sp\|P0AEG6\|DSBC_ECOLI | 81.435 | 237 | 43 | 1 | 1 | 237 | 1 | 236 | 4,50E-134 | 413 | 100 | BAC0138\|dsbC\|sp\|P0AEG6\|DSBC_ECOLI |
| 16158_chromosome | emmdR | *Phytobacter ursingii* | Pu-PT4b | | EGGCND_05014 | BAC0146\|emmdR\|tr\|D5CJ69\|D5CJ69_ENTC | 89.542 | 459 | 48 | 0 | 1 | 459 | 1 | 459 | 0 | 825 | 99 | BAC0146\|emmdR\|tr\|D5CJ69\|D5CJ69_ENTCC |
| 16158_chromosome | emrA | *Phytobacter ursingii* | Pu-PT4b | | EGGCND_03953 | BAC0147\|emrA\|sp\|P27303\|EMRA_ECOLI | 83.077 | 390 | 66 | 0 | 1 | 390 | 1 | 390 | 0 | 660 | 100 | BAC0147\|emrA\|sp\|P27303\|EMRA_ECOLI |
| 16158_chromosome | emrB | *Phytobacter ursingii* | Pu-PT4b | | EGGCND_03952 | BAC0148\|emrB\|sp\|P0AEJ0\|EMRB_ECOLI | 93.426 | 502 | 33 | 0 | 1 | 502 | 1 | 502 | 0 | 937 | 98 | BAC0148\|emrB\|sp\|P0AEJ0\|EMRB_ECOLI |
| 16158_chromosome | emrD | *Phytobacter ursingii* | Pu-PT4b | | EGGCND_04340 | BAC0149\|emrD\|sp\|P31442\|EMRD_ECOLI | 82.234 | 394 | 69 | 1 | 1 | 394 | 1 | 393 | 0 | 569 | 95 | BAC0149\|emrD\|sp\|P31442\|EMRD_ECOLI |
| 16158_chromosome | emrR | *Phytobacter ursingii* | Pu-PT4b | | EGGCND_03954 | BAC0559\|emrR\|sp\|P0ACR9\|MPRA_ECOLI | 90.857 | 175 | 16 | 0 | 1 | 175 | 1 | 175 | 4.55e-121 | 334 | 99 | BAC0559\|emrR\|sp\|P0ACR9\|MPRA_ECOLI |
| 16158_chromosome | fabI | *Phytobacter ursingii* | Pu-PT4b | | EGGCND_00791 | BAC0156\|fabI\|sp\|P0AEK4\|FABI_ECOLI | 93.893 | 262 | 16 | 0 | 1 | 262 | 1 | 262 | 0 | 510 | 100 | BAC0156\|fabI\|sp\|P0AEK4\|FABI_ECOLI |
| 16158_chromosome | fieF/yiip | *Phytobacter ursingii* | Pu-PT4b | | EGGCND_01394 | BAC0167\|fieF/yiip\|sp\|P69380\|FIEF_ECOLI | 87.671 | 292 | 36 | 0 | 1 | 292 | 1 | 292 | 0 | 516 | 99 | BAC0167\|fieF/yiip\|sp\|P69380\|FIEF_ECOLI |
| 16158_chromosome | glpF | *Phytobacter ursingii* | Pu-PT4b | | EGGCND_00350 | BAC0181\|glpF\|sp\|P0AER0\|GLPF_ECOLI | 92.308 | 78 | 6 | 0 | 1 | 78 | 1 | 78 | 2,22E-31 | 147 | 96 | BAC0181\|glpF\|sp\|P0AER0\|GLPF_ECOLI |
| 16158_chromosome | glpF | *Phytobacter ursingii* | Pu-PT4b | | EGGCND_01407 | BAC0181\|glpF\|sp\|P0AER0\|GLPF_ECOLI | 89.362 | 282 | 29 | 1 | 1 | 282 | 1 | 281 | 0 | 515 | 100 | BAC0181\|glpF\|sp\|P0AER0\|GLPF_ECOLI |
| 16158_chromosome | ibpA | *Phytobacter ursingii* | Pu-PT4b | | EGGCND_02911 | BAC0194\|ibpA\|sp\|P0C054\|IBPA_ECOLI | 94.161 | 137 | 8 | 0 | 1 | 137 | 1 | 137 | 1.9e-95 | 266 | 100 | BAC0194\|ibpA\|sp\|P0C054\|IBPA_ECOLI |
| 16158_chromosome | ibpB | *Phytobacter ursingii* | Pu-PT4b | | EGGCND_02912 | BAC0195\|ibpB\|sp\|P0C058\|IBPB_ECOLI | 80.986 | 142 | 27 | 0 | 1 | 142 | 1 | 142 | 5,01E-70 | 243 | 100 | BAC0195\|ibpB\|sp\|P0C058\|IBPB_ECOLI |
| 16158_chromosome | iclR | *Phytobacter ursingii* | Pu-PT4b | | EGGCND_03586 | BAC0196\|iclR\|sp\|P16528\|ICLR_ECOLI | 87.226 | 274 | 35 | 0 | 1 | 274 | 1 | 274 | 0 | 495 | 99 | BAC0196\|iclR\|sp\|P16528\|ICLR_ECOLI |
| 16158_chromosome | kexD | *Phytobacter ursingii* | Pu-PT4b | | EGGCND_04841 | BAC0492\|kexD\|tr\|A6TA71\|A6TA71_KLEP7 | 86.307 | 1037 | 142 | 0 | 1 | 1037 | 1 | 1037 | 0 | 1838 | 99 | BAC0492\|kexD\|tr\|A6TA71\|A6TA71_KLEP7 |
| 16158_chromosome | kpnE | *Phytobacter ursingii* | Pu-PT4b | | EGGCND_05224 | BAC0476\|kpnE\|tr\|C4X7Z3\|C4X7Z3_KLEPN | 80 | 120 | 24 | 0 | 1 | 120 | 1 | 120 | 4.06e-64 | 186 | 100 | BAC0476\|kpnE\|tr\|C4X7Z3\|C4X7Z3_KLEPN |
| 16158_chromosome | kpnF | *Phytobacter ursingii* | Pu-PT4b | | EGGCND_05225 | BAC0477\|kpnF\|tr\|C4X7Z4\|C4X7Z4_KLEPN | 82.569 | 109 | 19 | 0 | 1 | 109 | 1 | 109 | 3.55e-61 | 177 | 100 | BAC0477\|kpnF\|tr\|C4X7Z4\|C4X7Z4_KLEPN |
| 16158_chromosome | kpnO | *Phytobacter ursingii* | Pu-PT4b | | EGGCND_00946 | BAC0529\|kpnO\|tr\|C4XBC3\|C4XBC3_KLEPN | 81.067 | 375 | 59 | 3 | 1 | 373 | 1 | 365 | 0 | 602 | 100 | BAC0529\|kpnO\|tr\|C4XBC3\|C4XBC3_KLEPN |
| 16158_chromosome | marA | *Phytobacter ursingii* | Pu-PT4b | | EGGCND_05104 | BAC0560\|marA\|sp\|P0ACH5\|MARA_ECOLI | 92.126 | 127 | 10 | 0 | 1 | 127 | 1 | 127 | 2,63E-71 | 245 | 100 | BAC0560\|marA\|sp\|P0ACH5\|MARA_ECOLI |
| 16158_chromosome | marR | *Phytobacter ursingii* | Pu-PT4b | | EGGCND_05105 | BAC0561\|marR\|sp\|P27245\|MARR_ECOLI | 87.5 | 144 | 18 | 0 | 11 | 154 | 1 | 144 | 5,68E-79 | 266 | 94 | BAC0561\|marR\|sp\|P27245\|MARR_ECOLI |
| 16158_chromosome | mdfA/cmr | *Phytobacter ursingii* | Pu-PT4b | | EGGCND_03065 | BAC0208\|mdfA/cmr\|sp\|P0AEY8\|MDFA_ECO | 86.308 | 409 | 56 | 0 | 1 | 409 | 1 | 409 | 0 | 713 | 99 | BAC0208\|mdfA/cmr\|sp\|P0AEY8\|MDFA_ECOL |
| 16158_chromosome | mdtB/yegN | *Phytobacter ursingii* | Pu-PT4b | | EGGCND_02205 | BAC0211\|mdtB/yegN\|sp\|P76398\|MDTB_ECO | 89.904 | 1040 | 105 | 0 | 1 | 1040 | 1 | 1040 | 0 | 1832 | 100 | BAC0211\|mdtB/yegN\|sp\|P76398\|MDTB_ECOL |
| 16158_chromosome | mdtC/yegO | *Phytobacter ursingii* | Pu-PT4b | | EGGCND_02204 | BAC0212\|mdtC/yegO\|sp\|P76399\|MDTC_ECO | 89.951 | 1025 | 103 | 0 | 1 | 1025 | 1 | 1025 | 0 | 1828 | 100 | BAC0212\|mdtC/yegO\|sp\|P76399\|MDTC_ECO |
| 16158_chromosome | mdtG/yceE | *Phytobacter ursingii* | Pu-PT4b | | EGGCND_02779 | BAC0215\|mdtG/yceE\|sp\|P25744\|MDTG_ECO | 84.328 | 402 | 60 | 1 | 2 | 403 | 5 | 403 | 0 | 660 | 98 | BAC0215\|mdtG/yceE\|sp\|P25744\|MDTG_ECO |
| 16158_chromosome | mdtK/ydhE | *Phytobacter ursingii* | Pu-PT4b | | EGGCND_01683 | BAC0218\|mdtK/ydhE\|sp\|P37340\|MDTK_ECO | 88.84 | 457 | 51 | 0 | 1 | 457 | 1 | 457 | 0 | 810 | 100 | BAC0218\|mdtK/ydhE\|sp\|P37340\|MDTK_ECOL |
| 16158_chromosome | mgtA | *Phytobacter ursingii* | Pu-PT4b | | EGGCND_04276 | BAC0087\|mgtA\|sp\|P0ABB8\|ATMA_ECOLI | 85.683 | 901 | 126 | 1 | 1 | 901 | 1 | 898 | 0 | 1607 | 100 | BAC0087\|mgtA\|sp\|P0ABB8\|ATMA_ECOLI |
| 16158_chromosome | mntH/yfeP | *Phytobacter ursingii* | Pu-PT4b | | EGGCND_05055 | BAC0251\|mntH/yfeP\|sp\|P0A769\|MNTH_ECO | 89.563 | 412 | 43 | 0 | 1 | 412 | 1 | 412 | 0 | 728 | 100 | BAC0251\|mntH/yfeP\|sp\|P0A769\|MNTH_ECOL |
| 16158_chromosome | mntP/yebN | *Phytobacter ursingii* | Pu-PT4b | | EGGCND_00633 | BAC0252\|mntP/yebN\|sp\|P76264\|MNTP_ECO | 84.409 | 186 | 29 | 0 | 1 | 186 | 1 | 186 | 3,61E-100 | 323 | 99 | BAC0252\|mntP/yebN\|sp\|P76264\|MNTP_ECO |
| 16158_chromosome | mntR | *Phytobacter ursingii* | Pu-PT4b | | EGGCND_04245 | BAC0253\|mntR\|sp\|P0A9F1\|MNTR_ECOLI | 88.235 | 153 | 17 | 1 | 1 | 152 | 1 | 153 | 2.04e-93 | 263 | 97 | BAC0253\|mntR\|sp\|P0A9F1\|MNTR_ECOLI |
| 16158_chromosome | modA | *Phytobacter ursingii* | Pu-PT4b | | EGGCND_04188 | BAC0609\|modA\|sp\|P37329\|MODA_ECOLI | 84.314 | 255 | 40 | 0 | 1 | 255 | 1 | 255 | 2,11E-145 | 443 | 99 | BAC0609\|modA\|sp\|P37329\|MODA_ECOLI |
| 16158_chromosome | modB | *Phytobacter ursingii* | Pu-PT4b | | EGGCND_04189 | BAC0610\|modB\|sp\|P0AF01\|MODB_ECOLI | 92.576 | 229 | 17 | 0 | 1 | 229 | 1 | 229 | 1,09E-125 | 391 | 100 | BAC0610\|modB\|sp\|P0AF01\|MODB_ECOLI |
| 16158_chromosome | modC | *Phytobacter ursingii* | Pu-PT4b | | EGGCND_04190 | BAC0611\|modC\|sp\|P09833\|MODC_ECOLI | 86.648 | 352 | 47 | 0 | 1 | 352 | 1 | 352 | 0 | 590 | 100 | BAC0611\|modC\|sp\|P09833\|MODC_ECOLI |
| 16158_chromosome | ncrA | *Phytobacter ursingii* | Pu-PT4b | | EGGCND_00046 | BAC0698\|ncrA\|tr\|Q1KLR2\|Q1KLR2_SERMA | 82.407 | 432 | 76 | 0 | 1 | 432 | 1 | 432 | 0 | 718 | 100 | BAC0698\|ncrA\|tr\|Q1KLR2\|Q1KLR2_SERMA |
| 16158_chromosome | ncrC | *Phytobacter ursingii* | Pu-PT4b | | EGGCND_00048 | BAC0265\|ncrC\|tr\|D5CKG5\|D5CKG5_ENTCC | 86.649 | 382 | 43 | 2 | 1 | 382 | 1 | 374 | 0 | 683 | 99 | BAC0265\|ncrC\|tr\|D5CKG5\|D5CKG5_ENTCC |
| 16158_chromosome | nfsA | *Phytobacter ursingii* | Pu-PT4b | | EGGCND_03078 | BAC0540\|nfsA\|sp\|P17117\|NFSA_ECOLI | 82.083 | 240 | 43 | 0 | 1 | 240 | 1 | 240 | 1,55E-129 | 402 | 100 | BAC0540\|nfsA\|sp\|P17117\|NFSA_ECOLI |
| 16158_chromosome | nikA | *Phytobacter ursingii* | Pu-PT4b | | EGGCND_04503 | BAC0270\|nikA\|sp\|P33590\|NIKA_ECOLI | 81.071 | 523 | 99 | 0 | 1 | 523 | 2 | 524 | 0 | 896 | 100 | BAC0270\|nikA\|sp\|P33590\|NIKA_ECOLI |
| 16158_chromosome | nikB | *Phytobacter ursingii* | Pu-PT4b | | EGGCND_04502 | BAC0271\|nikB\|sp\|P33591\|NIKB_ECOLI | 83.758 | 314 | 51 | 0 | 1 | 314 | 1 | 314 | 0 | 548 | 100 | BAC0271\|nikB\|sp\|P33591\|NIKB_ECOLI |
| 16158_chromosome | nikC | *Phytobacter ursingii* | Pu-PT4b | | EGGCND_04501 | BAC0272\|nikC\|sp\|P0AFA9\|NIKC_ECOLI | 84.477 | 277 | 43 | 0 | 1 | 277 | 1 | 277 | 2,11E-146 | 447 | 100 | BAC0272\|nikC\|sp\|P0AFA9\|NIKC_ECOLI |
| 16158_chromosome | nikR | *Phytobacter ursingii* | Pu-PT4b | | EGGCND_04498 | BAC0275\|nikR\|sp\|P0A6Z6\|NIKR_ECOLI | 85.606 | 132 | 19 | 0 | 1 | 132 | 1 | 132 | 6.87e-72 | 207 | 89 | BAC0275\|nikR\|sp\|P0A6Z6\|NIKR_ECOLI |
| 16158_chromosome | nirB | *Phytobacter ursingii* | Pu-PT4b | | EGGCND_00047 | BAC0277\|nirB\|tr\|Q6RUG2\|Q6RUG2_KLEOX | 85.393 | 89 | 13 | 0 | 1 | 89 | 1 | 89 | 6,43E-39 | 158 | 100 | BAC0277\|nirB\|tr\|Q6RUG2\|Q6RUG2_KLEOX |
| 16158_chromosome | ostA/lptD | *Phytobacter ursingii* | Pu-PT4b | | EGGCND_04397 | BAC0296\|ostA/lptD\|sp\|P31554\|LPTD_ECOLI | 82.015 | 784 | 137 | 3 | 9 | 788 | 1 | 784 | 0 | 1363 | 99 | BAC0296\|ostA/lptD\|sp\|P31554\|LPTD_ECOLI |
| 16158_chromosome | oxyRkp | *Phytobacter ursingii* | Pu-PT4b | | EGGCND_01438 | BAC0536\|oxyRkp\|tr\|C4WZN6\|C4WZN6_KLE | 97.705 | 305 | 7 | 0 | 1 | 305 | 1 | 305 | 0 | 611 | 100 | BAC0536\|oxyRkp\|tr\|C4WZN6\|C4WZN6_KLEP |
| 16158_chromosome | phoB | *Phytobacter ursingii* | Pu-PT4b | | EGGCND_04064 | BAC0530\|phoB\|tr\|C4X6T6\|C4X6T6_KLEPN | 90.541 | 222 | 21 | 0 | 1 | 222 | 15 | 236 | 3,08E-135 | 415 | 99 | BAC0530\|phoB\|tr\|C4X6T6\|C4X6T6_KLEPN |
| 16158_chromosome | phoR | *Phytobacter ursingii* | Pu-PT4b | | EGGCND_04065 | BAC0531\|phoR\|tr\|C4X6T5\|C4X6T5_KLEPN | 81.172 | 478 | 89 | 1 | 1 | 477 | 5 | 482 | 0 | 823 | 99 | BAC0531\|phoR\|tr\|C4X6T5\|C4X6T5_KLEPN |

| | | | | | | | | | | | | | | | | | | |
|---|---|---|---|---|---|---|---|---|---|---|---|---|---|---|---|---|---|---|
| 16158_chromosome | pitA | *Phytobacter ursingii* | Pu-PT4b | | EGGCND_02139 | BAC0312\|pitA\|sp\|P0AFJ7\|PITA_ECOLI | 85.772 | 499 | 70 | 1 | 1 | 498 | 1 | 499 | 0 | 848 | 100 | BAC0312\|pitA\|sp\|P0AFJ7\|PITA_ECOLI |
| 16158_chromosome | pstA | *Phytobacter ursingii* | Pu-PT4b | | EGGCND_02881 | BAC0315\|pstA\|sp\|P07654\|PSTA_ECOLI | 91.186 | 295 | 26 | 0 | 1 | 295 | 1 | 295 | 0 | 541 | 100 | BAC0315\|pstA\|sp\|P07654\|PSTA_ECOLI |
| 16158_chromosome | pstB | *Phytobacter ursingii* | Pu-PT4b | | EGGCND_02882 | BAC0316\|pstB\|sp\|P0AAH0\|PSTB_ECOLI | 97.276 | 257 | 7 | 0 | 1 | 257 | 1 | 257 | 0 | 526 | 100 | BAC0316\|pstB\|sp\|P0AAH0\|PSTB_ECOLI |
| 16158_chromosome | pstC | *Phytobacter ursingii* | Pu-PT4b | | EGGCND_02880 | BAC0317\|pstC\|sp\|P0AGH8\|PSTC_ECOLI | 94.671 | 319 | 17 | 0 | 1 | 319 | 1 | 319 | 0 | 593 | 100 | BAC0317\|pstC\|sp\|P0AGH8\|PSTC_ECOLI |
| 16158_chromosome | pstS | *Phytobacter ursingii* | Pu-PT4b | | EGGCND_02879 | BAC0318\|pstS\|sp\|P0AG82\|PSTS_ECOLI | 87.861 | 346 | 42 | 0 | 1 | 346 | 1 | 346 | 0 | 602 | 100 | BAC0318\|pstS\|sp\|P0AG82\|PSTS_ECOLI |
| 16158_chromosome | rcnR/yohL | *Phytobacter ursingii* | Pu-PT4b | | EGGCND_03351 | BAC0332\|rcnR/yohL\|sp\|P64530\|RCNR_ECO | 87.778 | 90 | 11 | 0 | 1 | 90 | 1 | 90 | 2,35E-39 | 161 | 100 | BAC0332\|rcnR/yohL\|sp\|P64530\|RCNR_ECOL |
| 16158_chromosome | robA | *Phytobacter ursingii* | Pu-PT4b | | EGGCND_04460 | BAC0334\|robA\|sp\|P0ACI0\|ROB_ECOLI | 82.007 | 289 | 52 | 0 | 1 | 289 | 1 | 289 | 0 | 498 | 100 | BAC0334\|robA\|sp\|P0ACI0\|ROB_ECOLI |
| 16158_chromosome | rpoS | *Phytobacter ursingii* | Pu-PT4b | | EGGCND_00676 | BAC0335\|rpoS\|sp\|P35540\|RPOS_SHIFL | 98.788 | 330 | 4 | 0 | 1 | 330 | 1 | 330 | 0 | 652 | 100 | BAC0335\|rpoS\|sp\|P35540\|RPOS_SHIFL |
| 16158_chromosome | smdA | *Phytobacter ursingii* | Pu-PT4b | | EGGCND_04662 | BAC0353\|smdA\|tr\|A7VN01\|A7VN01_SERMA | 81.431 | 587 | 109 | 0 | 1 | 587 | 1 | 587 | 0 | 954 | 100 | BAC0353\|smdA\|tr\|A7VN01\|A7VN01_SERMA |
| 16158_chromosome | sodA | *Phytobacter ursingii* | Pu-PT4b | | EGGCND_01387 | BAC0368\|sodA\|sp\|P00448\|SODM_ECOLI | 97.087 | 206 | 6 | 0 | 1 | 206 | 1 | 206 | 1,32E-136 | 417 | 100 | BAC0368\|sodA\|sp\|P00448\|SODM_ECOLI |
| 16158_chromosome | sodB | *Phytobacter ursingii* | Pu-PT4b | | EGGCND_04927 | BAC0707\|sodB\|sp\|P0AGD3\|SODF_ECOLI | 90.674 | 193 | 18 | 0 | 1 | 193 | 1 | 193 | 4.61e-133 | 366 | 100 | BAC0707\|sodB\|sp\|P0AGD3\|SODF_ECOLI |
| 16158_chromosome | soxR | *Phytobacter ursingii* | Pu-PT4b | | EGGCND_02671 | BAC0370\|soxR\|sp\|P0ACS2\|SOXR_ECOLI | 90.132 | 152 | 15 | 0 | 1 | 152 | 1 | 152 | 3.24e-102 | 285 | 100 | BAC0370\|soxR\|sp\|P0ACS2\|SOXR_ECOLI |
| 16158_chromosome | soxS | *Phytobacter ursingii* | Pu-PT4b | | EGGCND_02672 | BAC0371\|soxS\|sp\|P0A9E2\|SOXS_ECOLI | 90.476 | 105 | 10 | 0 | 1 | 105 | 1 | 105 | 4.9e-69 | 197 | 98 | BAC0371\|soxS\|sp\|P0A9E2\|SOXS_ECOLI |
| 16158_chromosome | sugE | *Phytobacter ursingii* | Pu-PT4b | | EGGCND_01259 | BAC0378\|sugE\|sp\|P69937\|SUGE_ECOLI | 87.5 | 104 | 13 | 0 | 1 | 104 | 1 | 104 | 2.53e-59 | 172 | 99 | BAC0378\|sugE\|sp\|P69937\|SUGE_ECOLI |
| 16158_chromosome | tolC | *Phytobacter ursingii* | Pu-PT4b | | EGGCND_02944 | BAC0393\|tolC\|sp\|P02930\|TOLC_ECOLI | 86.777 | 484 | 60 | 2 | 1 | 480 | 1 | 484 | 0 | 823 | 99 | BAC0393\|tolC\|sp\|P02930\|TOLC_ECOLI |
| 16158_chromosome | ychH | *Phytobacter ursingii* | Pu-PT4b | | EGGCND_00310 | BAC0434\|ychH\|sp\|P0AB49\|YCHH_ECOLI | 86.957 | 92 | 11 | 1 | 1 | 91 | 1 | 92 | 1,89E-30 | 139 | 100 | BAC0434\|ychH\|sp\|P0AB49\|YCHH_ECOLI |
| 16158_chromosome | yieF | *Phytobacter ursingii* | Pu-PT4b | | EGGCND_02888 | BAC0541\|yieF\|sp\|P0AGE6\|YIEF_ECOLI | 83.422 | 187 | 31 | 0 | 1 | 187 | 1 | 187 | 8,88E-103 | 327 | 99 | BAC0541\|yieF\|sp\|P0AGE6\|YIEF_ECOLI |
| 16158_chromosome | zntR/yhdM | *Phytobacter ursingii* | Pu-PT4b | | EGGCND_00561 | BAC0462\|zntR/yhdM\|sp\|P0ACS5\|ZNTR_ECO | 86.429 | 140 | 19 | 0 | 1 | 140 | 1 | 140 | 8.27e-91 | 255 | 99 | BAC0462\|zntR/yhdM\|sp\|P0ACS5\|ZNTR_ECO |
| 16158_chromosome | znuB/yebI | *Phytobacter ursingii* | Pu-PT4b | | EGGCND_02014 | BAC0464\|znuB/yebI\|sp\|P39832\|ZNUB_ECOL | 92.337 | 261 | 20 | 0 | 1 | 261 | 1 | 261 | 7,69E-158 | 475 | 100 | BAC0464\|znuB/yebI\|sp\|P39832\|ZNUB_ECOLI |
| 16158_chromosome | znuC/yebM | *Phytobacter ursingii* | Pu-PT4b | | EGGCND_02015 | BAC0465\|znuC/yebM\|sp\|P0A9X1\|ZNUC_EC | 88 | 250 | 30 | 0 | 1 | 250 | 1 | 250 | 6,78E-149 | 449 | 99 | BAC0465\|znuC/yebM\|sp\|P0A9X1\|ZNUC_ECO |
| 16158_chromosome | zraR/hydH | *Phytobacter ursingii* | Pu-PT4b | | EGGCND_00227 | BAC0467\|zraR/hydH\|sp\|P14375\|ZRAR_ECO | 82.432 | 444 | 74 | 2 | 1 | 443 | 1 | 441 | 0 | 736 | 100 | BAC0467\|zraR/hydH\|sp\|P14375\|ZRAR_ECOL |
| 16158_chromosome | zupT/ygiE | *Phytobacter ursingii* | Pu-PT4b | | EGGCND_02948 | BAC0469\|zupT/ygiE\|sp\|P0A8H3\|ZUPT_ECO | 88.803 | 259 | 27 | 1 | 1 | 259 | 1 | 257 | 1,59E-140 | 431 | 100 | BAC0469\|zupT/ygiE\|sp\|P0A8H3\|ZUPT_ECOL |
| 16158_chromosome | zur/yjbK | *Phytobacter ursingii* | Pu-PT4b | | EGGCND_02689 | BAC0470\|zur/yjbK\|sp\|P0AC51\|ZUR_ECOLI | 88.304 | 171 | 20 | 0 | 1 | 171 | 1 | 171 | 1.9e-114 | 317 | 100 | BAC0470\|zur/yjbK\|sp\|P0AC51\|ZUR_ECOLI |
| 16294_plasmid_0 | arsA | *Phytobacter ursingii* | Pu-PT2 | 2 | DILMFI_0081 | BAC0030\|arsA\|sp\|P52145\|ARSA2_ECOLX | 98.971 | 583 | 6 | 0 | 1 | 583 | 1 | 583 | 0 | 1177 | 100 | BAC0030\|arsA\|sp\|P52145\|ARSA2_ECOLX |
| 16294_plasmid_0 | arsB | *Phytobacter ursingii* | Pu-PT2 | 2 | DILMFI_0047 | BAC0576\|arsB\|sp\|P52146\|ARSB2_ECOLX | 98.995 | 199 | 2 | 0 | 1 | 199 | 231 | 429 | 3.78e-137 | 385 | 100 | BAC0576\|arsB\|sp\|P52146\|ARSB2_ECOLX |
| 16294_plasmid_0 | arsC | *Phytobacter ursingii* | Pu-PT2 | 2 | DILMFI_0046 | BAC0583\|arsC\|sp\|P52147\|ARSC2_ECOLX | 99.291 | 141 | 1 | 0 | 1 | 141 | 1 | 141 | 1.43e-102 | 285 | 100 | BAC0583\|arsC\|sp\|P52147\|ARSC2_ECOLX |
| 16294_plasmid_0 | arsD | *Phytobacter ursingii* | Pu-PT2 | 2 | DILMFI_0082 | BAC0587\|arsD\|sp\|P52148\|ARSD2_ECOLX | 98.333 | 120 | 2 | 0 | 1 | 120 | 1 | 120 | 1,76E-71 | 245 | 100 | BAC0587\|arsD\|sp\|P52148\|ARSD2_ECOLX |
| 16294_plasmid_0 | arsR | *Phytobacter ursingii* | Pu-PT2 | 2 | DILMFI_0083 | BAC0591\|arsR\|sp\|P52144\|ARSR2_ECOLX | 100 | 117 | 0 | 0 | 1 | 117 | 1 | 117 | 2.09e-84 | 237 | 100 | BAC0591\|arsR\|sp\|P52144\|ARSR2_ECOLX |
| 16294_plasmid_0 | chrA | *Phytobacter ursingii* | Pu-PT2 | 2 | DILMFI_0008 | tr\|A0ABN6LZT4\|A0ABN6LZT4_9ENTR | 100 | 459 | 0 | 0 | 1 | 459 | 1 | 459 | 0 | 901 | 100 | tr\|A0ABN6LZT4\|A0ABN6LZT4_9ENTR |
| 16294_plasmid_0 | chrB | *Phytobacter ursingii* | Pu-PT2 | 2 | DILMFI_0009 | tr\|A0ABN6LZX9\|A0ABN6LZX9_9ENTR | 100 | 325 | 0 | 0 | 1 | 325 | 1 | 325 | 0 | 665 | 100 | tr\|A0ABN6LZX9\|A0ABN6LZX9_9ENTR |
| 16294_plasmid_0 | merA | *Phytobacter ursingii* | Pu-PT2 | 2 | DILMFI_0037 | sp\|Q51772\|MERA_PSEFL | 99.635 | 548 | 2 | 0 | 1 | 548 | 1 | 548 | 0 | 1105 | 100 | sp\|Q51772\|MERA_PSEFL |
| 16294_plasmid_0 | merD | *Phytobacter ursingii* | Pu-PT2 | 2 | DILMFI_0038 | BAC0666\|merD\|tr\|O66018\|O66018_PSEST | 98.347 | 121 | 2 | 0 | 1 | 121 | 1 | 121 | 8.27e-83 | 233 | 100 | BAC0666\|merD\|tr\|O66018\|O66018_PSEST |
| 16294_plasmid_0 | merE | *Phytobacter ursingii* | Pu-PT2 | 2 | DILMFI_0039 | BAC0672\|merE\|tr\|Q79BE4\|Q79BE4_PSEST | 100 | 78 | 0 | 0 | 1 | 78 | 1 | 78 | 3,10E-38 | 157 | 100 | BAC0672\|merE\|tr\|Q79BE4\|Q79BE4_PSEST |
| 16294_plasmid_0 | merF | *Phytobacter ursingii* | Pu-PT2 | 2 | DILMFI_0036 | BAC0228\|merF\|tr\|Q2QCN0\|Q2QCN0_9PSED | 100 | 81 | 0 | 0 | 1 | 81 | 1 | 81 | 8,24E-40 | 159 | 100 | BAC0228\|merF\|tr\|Q2QCN0\|Q2QCN0_9PSED |
| 16294_plasmid_0 | merP | *Phytobacter ursingii* | Pu-PT2 | 2 | DILMFI_0035 | sp\|Q51770\|MERP_PSEFL | 100 | 91 | 0 | 0 | 1 | 91 | 1 | 91 | 4.01e-62 | 179 | 100 | sp\|Q51770\|MERP_PSEFL |
| 16294_plasmid_0 | merR2 | *Phytobacter ursingii* | Pu-PT2 | 2 | DILMFI_0033 | BAC0688\|merR2\|tr\|Q79B70\|Q79B70_PSEST | 94.444 | 144 | 8 | 0 | 1 | 144 | 1 | 144 | 1,18E-85 | 283 | 100 | BAC0688\|merR2\|tr\|Q79B70\|Q79B70_PSEST |
| 16294_plasmid_0 | merT | *Phytobacter ursingii* | Pu-PT2 | 2 | DILMFI_0034 | sp\|Q51769\|MERT_PSEFL | 99.138 | 116 | 1 | 0 | 1 | 116 | 1 | 116 | 4,95E-63 | 223 | 100 | sp\|Q51769\|MERT_PSEFL |
| 16294_plasmid_0 | ncrA | *Phytobacter ursingii* | Pu-PT2 | 2 | DILMFI_0013 | BAC0263\|ncrA\|tr\|Q06VT3\|Q06VT3_9BACT | 100 | 432 | 0 | 0 | 1 | 432 | 1 | 432 | 0 | 865 | 100 | BAC0263\|ncrA\|tr\|Q06VT3\|Q06VT3_9BACT |
| 16294_plasmid_0 | ncrB | *Phytobacter ursingii* | Pu-PT2 | 2 | DILMFI_0014 | BAC0264\|ncrB\|tr\|Q06VT2\|Q06VT2_9BACT | 100 | 89 | 0 | 0 | 1 | 89 | 1 | 89 | 1.15e-61 | 177 | 100 | BAC0264\|ncrB\|tr\|Q06VT2\|Q06VT2_9BACT |
| 16294_plasmid_0 | ncrC | *Phytobacter ursingii* | Pu-PT2 | 2 | DILMFI_0015 | BAC0265\|ncrC\|tr\|D5CKG5\|D5CKG5_ENTCC | 100 | 376 | 0 | 0 | 1 | 376 | 1 | 376 | 0 | 768 | 100 | BAC0265\|ncrC\|tr\|D5CKG5\|D5CKG5_ENTCC |
| 16294_plasmid_0 | ncrY | *Phytobacter ursingii* | Pu-PT2 | 2 | DILMFI_0016 | BAC0266\|ncrY\|tr\|Q06VT0\|Q06VT0_9BACT | 100 | 136 | 0 | 0 | 1 | 136 | 5 | 140 | 1,67E-85 | 282 | 100 | BAC0266\|ncrY\|tr\|Q06VT0\|Q06VT0_9BACT |
| 16294_plasmid_0 | pcoA | *Phytobacter ursingii* | Pu-PT2 | 2 | DILMFI_0152 | BAC0303\|pcoA\|sp\|Q47452\|PCOA_ECOLX | 100 | 605 | 0 | 0 | 1 | 605 | 1 | 605 | 0 | 1255 | 100 | BAC0303\|pcoA\|sp\|Q47452\|PCOA_ECOLX |
| 16294_plasmid_0 | pcoB | *Phytobacter ursingii* | Pu-PT2 | 2 | DILMFI_0153 | BAC0304\|pcoB\|sp\|Q47453\|PCOB_ECOLX | 99.662 | 296 | 1 | 0 | 3 | 298 | 1 | 296 | 0 | 608 | 99 | BAC0304\|pcoB\|sp\|Q47453\|PCOB_ECOLX |
| 16294_plasmid_0 | pcoC | *Phytobacter ursingii* | Pu-PT2 | 2 | DILMFI_0154 | BAC0305\|pcoC\|sp\|Q47454\|PCOC_ECOLX | 100 | 126 | 0 | 0 | 1 | 126 | 1 | 126 | 1,04E-75 | 256 | 100 | BAC0305\|pcoC\|sp\|Q47454\|PCOC_ECOLX |
| 16294_plasmid_0 | pcoD | *Phytobacter ursingii* | Pu-PT2 | 2 | DILMFI_0155 | BAC0306\|pcoD\|sp\|Q47455\|PCOD_ECOLX | 100 | 309 | 0 | 0 | 1 | 309 | 1 | 309 | 0 | 612 | 100 | BAC0306\|pcoD\|sp\|Q47455\|PCOD_ECOLX |
| 16294_plasmid_0 | pcoE | *Phytobacter ursingii* | Pu-PT2 | 2 | DILMFI_0158 | BAC0307\|pcoE\|sp\|Q47459\|PCOE_ECOLX | 90.972 | 144 | 13 | 0 | 1 | 144 | 1 | 144 | 1.94e-83 | 237 | 100 | BAC0307\|pcoE\|sp\|Q47459\|PCOE_ECOLX |
| 16294_plasmid_0 | pcoR | *Phytobacter ursingii* | Pu-PT2 | 2 | DILMFI_0156 | BAC0308\|pcoR\|sp\|Q47456\|PCOR_ECOLX | 100 | 226 | 0 | 0 | 1 | 226 | 1 | 226 | 6,75E-153 | 457 | 100 | BAC0308\|pcoR\|sp\|Q47456\|PCOR_ECOLX |
| 16294_plasmid_0 | pcoS | *Phytobacter ursingii* | Pu-PT2 | 2 | DILMFI_0157 | BAC0309\|pcoS\|sp\|Q47457\|PCOS_ECOLX | 98.712 | 466 | 6 | 0 | 1 | 466 | 1 | 466 | 0 | 945 | 100 | BAC0309\|pcoS\|sp\|Q47457\|PCOS_ECOLX |
| 16294_plasmid_0 | silA | *Phytobacter ursingii* | Pu-PT2 | 2 | DILMFI_0145 | BAC0341\|silA\|sp\|Q9ZHC9\|SILA_SALTM | 99.141 | 1048 | 9 | 0 | 1 | 1048 | 1 | 1048 | 0 | 2103 | 100 | BAC0341\|silA\|sp\|Q9ZHC9\|SILA_SALTM |
| 16294_plasmid_0 | silB | *Phytobacter ursingii* | Pu-PT2 | 2 | DILMFI_0144 | BAC0342\|silB\|sp\|Q9ZHD0\|SILB_SALTM | 96.047 | 430 | 17 | 0 | 1 | 430 | 1 | 430 | 0 | 857 | 100 | BAC0342\|silB\|sp\|Q9ZHD0\|SILB_SALTM |
| 16294_plasmid_0 | silC | *Phytobacter ursingii* | Pu-PT2 | 2 | DILMFI_0142 | BAC0343\|silC\|sp\|Q9ZHD2\|SILC_SALTM | 96.529 | 461 | 16 | 0 | 1 | 461 | 1 | 461 | 0 | 907 | 100 | BAC0343\|silC\|sp\|Q9ZHD2\|SILC_SALTM |
| 16294_plasmid_0 | silE | *Phytobacter ursingii* | Pu-PT2 | 2 | DILMFI_0139 | BAC0344\|silE\|sp\|Q9Z4N3\|SILE_SALTM | 85.315 | 143 | 21 | 0 | 1 | 143 | 1 | 143 | 1,68E-72 | 249 | 100 | BAC0344\|silE\|sp\|Q9Z4N3\|SILE_SALTM |
| 16294_plasmid_0 | silF | *Phytobacter ursingii* | Pu-PT2 | 2 | DILMFI_0143 | tr\|R4WBT7\|R4WBT7_KLEPN | 97.436 | 117 | 3 | 0 | 1 | 117 | 1 | 117 | 1.37e-82 | 232 | 100 | tr\|R4WBT7\|R4WBT7_KLEPN |
| 16294_plasmid_0 | silP | *Phytobacter ursingii* | Pu-PT2 | 2 | DILMFI_0147 | BAC0346\|silP\|sp\|Q9ZHC7\|SILP_SALTM | 97.052 | 814 | 23 | 1 | 1 | 813 | 11 | 824 | 0 | 1610 | 100 | BAC0346\|silP\|sp\|Q9ZHC7\|SILP_SALTM |
| 16294_plasmid_0 | silR | *Phytobacter ursingii* | Pu-PT2 | 2 | DILMFI_0141 | BAC0347\|silR\|sp\|Q9ZHD3\|SILR_SALTM | 92.982 | 228 | 14 | 2 | 1 | 226 | 1 | 228 | 1,07E-136 | 419 | 100 | BAC0347\|silR\|sp\|Q9ZHD3\|SILR_SALTM |
| 16294_plasmid_0 | silS | *Phytobacter ursingii* | Pu-PT2 | 2 | DILMFI_0140 | BAC0348\|silS\|sp\|Q9ZHD4\|SILS_SALTM | 92.915 | 494 | 31 | 3 | 1 | 490 | 1 | 494 | 0 | 923 | 99 | BAC0348\|silS\|sp\|Q9ZHD4\|SILS_SALTM |
| 16294_chromosome | acrA | *Phytobacter ursingii* | Pu-PT2 | | DLAFFL_03987 | BAC0005\|acrA\|sp\|P0AE06\|ACRA_ECOLI | 84.461 | 399 | 60 | 1 | 1 | 399 | 1 | 397 | 0 | 647 | 100 | BAC0005\|acrA\|sp\|P0AE06\|ACRA_ECOLI |
| 16294_chromosome | acrB | *Phytobacter ursingii* | Pu-PT2 | | DLAFFL_03988 | BAC0006\|acrB\|sp\|P31224\|ACRB_ECOLI | 89.514 | 1049 | 110 | 0 | 1 | 1049 | 1 | 1049 | 0 | 1915 | 100 | BAC0006\|acrB\|sp\|P31224\|ACRB_ECOLI |
| 16294_chromosome | acrD | *Phytobacter ursingii* | Pu-PT2 | | DLAFFL_03259 | BAC0563\|acrD\|tr\|Q8ZN77\|Q8ZN77_SALTY | 90.628 | 1035 | 97 | 0 | 1 | 1035 | 1 | 1035 | 0 | 1943 | 99 | BAC0563\|acrD\|tr\|Q8ZN77\|Q8ZN77_SALTY |
| 16294_chromosome | actP/yjcG | *Phytobacter ursingii* | Pu-PT2 | | DLAFFL_05146 | BAC0564\|actP/yjcG\|sp\|P32705\|ACTP_ECOL | 91.075 | 549 | 49 | 0 | 1 | 549 | 1 | 549 | 0 | 1011 | 100 | BAC0564\|actP/yjcG\|sp\|P32705\|ACTP_ECOLI |
| 16294_chromosome | arsA | *Phytobacter ursingii* | Pu-PT2 | | DLAFFL_05310 | BAC0571\|arsA\|sp\|O50593\|ARSA_ACIMA | 93.986 | 582 | 35 | 0 | 1 | 582 | 1 | 582 | 0 | 1121 | 99 | BAC0571\|arsA\|sp\|O50593\|ARSA_ACIMA |
| 16294_chromosome | arsB | *Phytobacter ursingii* | Pu-PT2 | | DLAFFL_00102 | BAC0578\|arsB\|tr\|O50594\|O50594_ACIMU | 97.487 | 199 | 5 | 0 | 1 | 199 | 231 | 429 | 2.54e-135 | 381 | 100 | BAC0578\|arsB\|tr\|O50594\|O50594_ACIMU |
| 16294_chromosome | arsB | *Phytobacter ursingii* | Pu-PT2 | | DLAFFL_04621 | BAC0578\|arsB\|tr\|O50594\|O50594_ACIMU | 87.383 | 428 | 54 | 0 | 1 | 428 | 1 | 428 | 0 | 726 | 99 | BAC0578\|arsB\|tr\|O50594\|O50594_ACIMU |
| 16294_chromosome | arsC | *Phytobacter ursingii* | Pu-PT2 | | DLAFFL_00101 | BAC0584\|arsC\|sp\|O50595\|ARSC_ACIMA | 95.035 | 141 | 7 | 0 | 1 | 141 | 1 | 141 | 5.36e-100 | 278 | 100 | BAC0584\|arsC\|sp\|O50595\|ARSC_ACIMA |
| 16294_chromosome | arsC | *Phytobacter ursingii* | Pu-PT2 | | DLAFFL_04620 | BAC0582\|arsC\|sp\|P08692\|ARSC1_ECOLX | 84.286 | 140 | 22 | 0 | 1 | 140 | 1 | 140 | 4,57E-73 | 251 | 99 | BAC0582\|arsC\|sp\|P08692\|ARSC1_ECOLX |
| 16294_chromosome | arsD | *Phytobacter ursingii* | Pu-PT2 | | DLAFFL_05311 | BAC0587\|arsD\|sp\|P52148\|ARSD2_ECOLX | 91.667 | 120 | 10 | 0 | 1 | 120 | 1 | 120 | 6.37e-83 | 233 | 100 | BAC0587\|arsD\|sp\|P52148\|ARSD2_ECOLX |
| 16294_chromosome | arsR | *Phytobacter ursingii* | Pu-PT2 | | DLAFFL_05312 | BAC0591\|arsR\|sp\|P52144\|ARSR2_ECOLX | 89.474 | 114 | 12 | 0 | 3 | 116 | 4 | 117 | 1,83E-57 | 209 | 98 | BAC0591\|arsR\|sp\|P52144\|ARSR2_ECOLX |
| 16294_chromosome | baeR | *Phytobacter ursingii* | Pu-PT2 | | DLAFFL_02181 | BAC0039\|baeR\|sp\|P69228\|BAER_ECOLI | 93.333 | 240 | 16 | 0 | 1 | 240 | 1 | 240 | 1,82E-151 | 457 | 100 | BAC0039\|baeR\|sp\|P69228\|BAER_ECOLI |
| 16294_chromosome | bcr | *Phytobacter ursingii* | Pu-PT2 | | DLAFFL_04201 | BAC0041\|bcr\|sp\|P28246\|BCR_ECOLI | 86.364 | 396 | 54 | 0 | 1 | 396 | 1 | 396 | 0 | 663 | 99 | BAC0041\|bcr\|sp\|P28246\|BCR_ECOLI |
| 16294_chromosome | bhsA/ycfR/com | *Phytobacter ursingii* | Pu-PT2 | | DLAFFL_02706 | BAC0049\|bhsA/ycfR/comC\|sp\|P0AB40\|BHSA | 81.176 | 85 | 16 | 0 | 1 | 85 | 1 | 85 | 8.06e-48 | 142 | 100 | BAC0049\|bhsA/ycfR/comC\|sp\|P0AB40\|BHSA_ |
| 16294_chromosome | copA | *Phytobacter ursingii* | Pu-PT2 | | DLAFFL_01297 | BAC0725\|copA\|sp\|Q59385\|COPA_ECOLI | 85.132 | 834 | 123 | 1 | 1 | 833 | 1 | 834 | 0 | 1400 | 100 | BAC0725\|copA\|sp\|Q59385\|COPA_ECOLI |
| 16294_chromosome | corA | *Phytobacter ursingii* | Pu-PT2 | | DLAFFL_00112 | BAC0641\|corA\|sp\|P0A2R8\|CORA_SALTY | 95.253 | 316 | 15 | 0 | 1 | 316 | 1 | 316 | 0 | 616 | 100 | BAC0641\|corA\|sp\|P0A2R8\|CORA_SALTY |
| 16294_chromosome | corC | *Phytobacter ursingii* | Pu-PT2 | | DLAFFL_01855 | BAC0088\|corC\|sp\|P0A2L3\|CORC_SALTY | 93.836 | 292 | 17 | 1 | 1 | 291 | 1 | 292 | 0 | 528 | 100 | BAC0088\|corC\|sp\|P0A2L3\|CORC_SALTY |
| 16294_chromosome | corD | *Phytobacter ursingii* | Pu-PT2 | | DLAFFL_03885 | BAC0644\|corD\|sp\|Q56017\|APAG_SALTY | 85.6 | 125 | 18 | 0 | 1 | 125 | 1 | 125 | 1,25E-61 | 221 | 100 | BAC0644\|corD\|sp\|Q56017\|APAG_SALTY |
| 16294_chromosome | cpxA | *Phytobacter ursingii* | Pu-PT2 | | DLAFFL_02978 | BAC0532\|cpxA\|tr\|C4WZK5\|C4WZK5_KLEPN | 94.311 | 457 | 26 | 0 | 1 | 457 | 1 | 457 | 0 | 819 | 100 | BAC0532\|cpxA\|tr\|C4WZK5\|C4WZK5_KLEPN |
| 16294_chromosome | cpxR | *Phytobacter ursingii* | Pu-PT2 | | DLAFFL_02979 | BAC0533\|cpxR\|tr\|C4WZK6\|C4WZK6_KLEPN | 96.121 | 232 | 9 | 0 | 1 | 232 | 1 | 232 | 4.62e-155 | 425 | 100 | BAC0533\|cpxR\|tr\|C4WZK6\|C4WZK6_KLEPN |
| 16294_chromosome | cueR/ybbI | *Phytobacter ursingii* | Pu-PT2 | | DLAFFL_01298 | BAC0105\|cueR/ybbI\|sp\|P0A9G4\|CUER_ECO | 85.075 | 134 | 20 | 0 | 1 | 134 | 1 | 134 | 9,91E-72 | 244 | 96 | BAC0105\|cueR/ybbI\|sp\|P0A9G4\|CUER_ECOL |
| 16294_chromosome | cutE/lnt | *Phytobacter ursingii* | Pu-PT2 | | DLAFFL_01854 | BAC0115\|cutE/lnt\|sp\|P23930\|LNT_ECOLI | 83.953 | 511 | 82 | 0 | 1 | 511 | 1 | 511 | 0 | 887 | 99 | BAC0115\|cutE/lnt\|sp\|P23930\|LNT_ECOLI |
| 16294_chromosome | dsbA | *Phytobacter ursingii* | Pu-PT2 | | DLAFFL_02908 | BAC0136\|dsbA\|sp\|P0AEG4\|DSBA_ECOLI | 81.25 | 208 | 38 | 1 | 1 | 207 | 1 | 208 | 5.04e-131 | 362 | 100 | BAC0136\|dsbA\|sp\|P0AEG4\|DSBA_ECOLI |
| 16294_chromosome | dsbB | *Phytobacter ursingii* | Pu-PT2 | | DLAFFL_03565 | BAC0137\|dsbB\|sp\|P0A6M2\|DSBB_ECOLI | 81.818 | 176 | 32 | 0 | 1 | 176 | 1 | 176 | 2.84e-111 | 310 | 100 | BAC0137\|dsbB\|sp\|P0A6M2\|DSBB_ECOLI |
| 16294_chromosome | dsbC | *Phytobacter ursingii* | Pu-PT2 | | DLAFFL_00223 | BAC0138\|dsbC\|sp\|P0AEG6\|DSBC_ECOLI | 81.435 | 237 | 43 | 1 | 1 | 237 | 1 | 236 | 4.6e-150 | 413 | 100 | BAC0138\|dsbC\|sp\|P0AEG6\|DSBC_ECOLI |
| 16294_chromosome | emmdR | *Phytobacter ursingii* | Pu-PT2 | | DLAFFL_00131 | BAC0146\|emmdR\|tr\|D5CJ69\|D5CJ69_ENTC | 89.542 | 459 | 48 | 0 | 1 | 459 | 1 | 459 | 0 | 825 | 99 | BAC0146\|emmdR\|tr\|D5CJ69\|D5CJ69_ENTCC |
| 16294_chromosome | emrA | *Phytobacter ursingii* | Pu-PT2 | | DLAFFL_01763 | BAC0147\|emrA\|sp\|P27303\|EMRA_ECOLI | 83.077 | 390 | 66 | 0 | 1 | 390 | 1 | 390 | 0 | 660 | 100 | BAC0147\|emrA\|sp\|P27303\|EMRA_ECOLI |
| 16294_chromosome | emrB | *Phytobacter ursingii* | Pu-PT2 | | DLAFFL_01764 | BAC0148\|emrB\|sp\|P0AEJ0\|EMRB_ECOLI | 93.625 | 502 | 32 | 0 | 1 | 502 | 1 | 502 | 0 | 938 | 98 | BAC0148\|emrB\|sp\|P0AEJ0\|EMRB_ECOLI |
| 16294_chromosome | emrD | *Phytobacter ursingii* | Pu-PT2 | | DLAFFL_04159 | BAC0149\|emrD\|sp\|P31442\|EMRD_ECOLI | 82.741 | 394 | 67 | 1 | 1 | 394 | 1 | 393 | 0 | 570 | 95 | BAC0149\|emrD\|sp\|P31442\|EMRD_ECOLI |
| 16294_chromosome | emrR | *Phytobacter ursingii* | Pu-PT2 | | DLAFFL_01762 | BAC0559\|emrR\|sp\|P0ACR9\|MPRA_ECOLI | 90.857 | 175 | 16 | 0 | 1 | 175 | 1 | 175 | 4.55e-121 | 334 | 99 | BAC0559\|emrR\|sp\|P0ACR9\|MPRA_ECOLI |
| 16294_chromosome | fabI | *Phytobacter ursingii* | Pu-PT2 | | DLAFFL_03356 | BAC0156\|fabI\|sp\|P0AEK4\|FABI_ECOLI | 93.893 | 262 | 16 | 0 | 1 | 262 | 1 | 262 | 0 | 510 | 100 | BAC0156\|fabI\|sp\|P0AEK4\|FABI_ECOLI |
| 16294_chromosome | fieF/yiip | *Phytobacter ursingii* | Pu-PT2 | | DLAFFL_02981 | BAC0167\|fieF/yiip\|sp\|P69380\|FIEF_ECOLI | 87.671 | 292 | 36 | 0 | 1 | 292 | 1 | 292 | 0 | 516 | 99 | BAC0167\|fieF/yiip\|sp\|P69380\|FIEF_ECOLI |
| 16294_chromosome | glpF | *Phytobacter ursingii* | Pu-PT2 | | DLAFFL_00493 | BAC0181\|glpF\|sp\|P0AER0\|GLPF_ECOLI | 92.308 | 78 | 6 | 0 | 1 | 78 | 1 | 78 | 2.81e-47 | 147 | 94 | BAC0181\|glpF\|sp\|P0AER0\|GLPF_ECOLI |
| 16294_chromosome | glpF | *Phytobacter ursingii* | Pu-PT2 | | DLAFFL_02994 | BAC0181\|glpF\|sp\|P0AER0\|GLPF_ECOLI | 89.362 | 282 | 29 | 1 | 1 | 282 | 1 | 281 | 0 | 515 | 100 | BAC0181\|glpF\|sp\|P0AER0\|GLPF_ECOLI |
| 16294_chromosome | ibpA | *Phytobacter ursingii* | Pu-PT2 | | DLAFFL_04147 | BAC0194\|ibpA\|sp\|P0C054\|IBPA_ECOLI | 94.161 | 137 | 8 | 0 | 1 | 137 | 1 | 137 | 1.9e-95 | 266 | 100 | BAC0194\|ibpA\|sp\|P0C054\|IBPA_ECOLI |

| | | | | | | | | | | | | | | | | | | |
|---|---|---|---|---|---|---|---|---|---|---|---|---|---|---|---|---|---|---|
| 16294_chromosome | ibpB | *Phytobacter ursingii* | Pu-PT2 | | DLAFFL_04148 | BAC0195\|ibpB\|sp\|P0C058\|IBPB_ECOLI | 80.986 | 142 | 27 | 0 | 1 | 142 | 1 | 142 | 5,01E-70 | 243 | 100 | BAC0195\|ibpB\|sp\|P0C058\|IBPB_ECOLI |
| 16294_chromosome | iclR | *Phytobacter ursingii* | Pu-PT2 | | DLAFFL_02609 | BAC0196\|iclR\|sp\|P16528\|ICLR_ECOLI | 87.591 | 274 | 34 | 0 | 1 | 274 | 1 | 274 | 0 | 496 | 99 | BAC0196\|iclR\|sp\|P16528\|ICLR_ECOLI |
| 16294_chromosome | kexD | *Phytobacter ursingii* | Pu-PT2 | | DLAFFL_04846 | BAC0492\|kexD\|tr\|A6TA71\|A6TA71_KLEP7 | 86.307 | 1037 | 142 | 0 | 1 | 1037 | 1 | 1037 | 0 | 1838 | 99 | BAC0492\|kexD\|tr\|A6TA71\|A6TA71_KLEP7 |
| 16294_chromosome | kpnE | *Phytobacter ursingii* | Pu-PT2 | | DLAFFL_00447 | BAC0476\|kpnE\|tr\|C4X7Z3\|C4X7Z3_KLEPN | 81.667 | 120 | 22 | 0 | 1 | 120 | 1 | 120 | 7.34e-65 | 188 | 100 | BAC0476\|kpnE\|tr\|C4X7Z3\|C4X7Z3_KLEPN |
| 16294_chromosome | kpnF | *Phytobacter ursingii* | Pu-PT2 | | DLAFFL_00446 | BAC0477\|kpnF\|tr\|C4X7Z4\|C4X7Z4_KLEPN | 82.569 | 109 | 19 | 0 | 1 | 109 | 1 | 109 | 1.02e-61 | 179 | 100 | BAC0477\|kpnF\|tr\|C4X7Z4\|C4X7Z4_KLEPN |
| 16294_chromosome | kpnO | *Phytobacter ursingii* | Pu-PT2 | | DLAFFL_04218 | BAC0529\|kpnO\|tr\|C4XBC3\|C4XBC3_KLEPN | 81.333 | 375 | 58 | 3 | 1 | 373 | 1 | 365 | 0 | 603 | 100 | BAC0529\|kpnO\|tr\|C4XBC3\|C4XBC3_KLEPN |
| 16294_chromosome | marA | *Phytobacter ursingii* | Pu-PT2 | | DLAFFL_00645 | BAC0560\|marA\|sp\|P0ACH5\|MARA_ECOLI | 92.126 | 127 | 10 | 0 | 1 | 127 | 1 | 127 | 2,63E-71 | 245 | 100 | BAC0560\|marA\|sp\|P0ACH5\|MARA_ECOLI |
| 16294_chromosome | marR | *Phytobacter ursingii* | Pu-PT2 | | DLAFFL_00644 | BAC0561\|marR\|sp\|P27245\|MARR_ECOLI | 87.5 | 144 | 18 | 0 | 11 | 154 | 1 | 144 | 5,68E-79 | 266 | 94 | BAC0561\|marR\|sp\|P27245\|MARR_ECOLI |
| 16294_chromosome | mdfA/cmr | *Phytobacter ursingii* | Pu-PT2 | | DLAFFL_02478 | BAC0208\|mdfA/cmr\|sp\|P0AEY8\|MDFA_ECO | 86.308 | 409 | 56 | 0 | 1 | 409 | 1 | 409 | 0 | 713 | 99 | BAC0208\|mdfA/cmr\|sp\|P0AEY8\|MDFA_ECOL |
| 16294_chromosome | mdtB/yegN | *Phytobacter ursingii* | Pu-PT2 | | DLAFFL_02185 | BAC0211\|mdtB/yegN\|sp\|P76398\|MDTB_EC | 89.808 | 1040 | 106 | 0 | 1 | 1040 | 1 | 1040 | 0 | 1830 | 100 | BAC0211\|mdtB/yegN\|sp\|P76398\|MDTB_ECO |
| 16294_chromosome | mdtC/yegO | *Phytobacter ursingii* | Pu-PT2 | | DLAFFL_02184 | BAC0212\|mdtC/yegO\|sp\|P76399\|MDTC_EC | 90.049 | 1025 | 102 | 0 | 1 | 1025 | 1 | 1025 | 0 | 1827 | 100 | BAC0212\|mdtC/yegO\|sp\|P76399\|MDTC_ECO |
| 16294_chromosome | mdtG/yceE | *Phytobacter ursingii* | Pu-PT2 | | DLAFFL_02644 | BAC0215\|mdtG/yceE\|sp\|P25744\|MDTG_EC | 84.328 | 402 | 60 | 1 | 2 | 403 | 5 | 403 | 0 | 660 | 98 | BAC0215\|mdtG/yceE\|sp\|P25744\|MDTG_ECO |
| 16294_chromosome | mdtK/ydhE | *Phytobacter ursingii* | Pu-PT2 | | DLAFFL_02868 | BAC0218\|mdtK/ydhE\|sp\|P37340\|MDTK_EC | 88.84 | 457 | 51 | 0 | 1 | 457 | 1 | 457 | 0 | 811 | 100 | BAC0218\|mdtK/ydhE\|sp\|P37340\|MDTK_ECO |
| 16294_chromosome | mgtA | *Phytobacter ursingii* | Pu-PT2 | | DLAFFL_04942 | BAC0087\|mgtA\|sp\|P0ABB8\|ATMA_ECOLI | 85.794 | 901 | 125 | 1 | 1 | 901 | 1 | 898 | 0 | 1608 | 100 | BAC0087\|mgtA\|sp\|P0ABB8\|ATMA_ECOLI |
| 16294_chromosome | mntH/yfeP | *Phytobacter ursingii* | Pu-PT2 | | DLAFFL_00024 | BAC0251\|mntH/yfeP\|sp\|P0A769\|MNTH_EC | 89.563 | 412 | 43 | 0 | 1 | 412 | 1 | 412 | 0 | 728 | 100 | BAC0251\|mntH/yfeP\|sp\|P0A769\|MNTH_ECO |
| 16294_chromosome | mntP/yebN | *Phytobacter ursingii* | Pu-PT2 | | DLAFFL_03591 | BAC0252\|mntP/yebN\|sp\|P76264\|MNTP_EC | 84.409 | 186 | 29 | 0 | 1 | 186 | 1 | 186 | 7,45E-101 | 322 | 99 | BAC0252\|mntP/yebN\|sp\|P76264\|MNTP_ECO |
| 16294_chromosome | mntR | *Phytobacter ursingii* | Pu-PT2 | | DLAFFL_01396 | BAC0253\|mntR\|sp\|P0A9F1\|MNTR_ECOLI | 88.235 | 153 | 17 | 1 | 1 | 152 | 1 | 153 | 2.04e-93 | 263 | 97 | BAC0253\|mntR\|sp\|P0A9F1\|MNTR_ECOLI |
| 16294_chromosome | modA | *Phytobacter ursingii* | Pu-PT2 | | DLAFFL_01244 | BAC0609\|modA\|sp\|P37329\|MODA_ECOLI | 83.922 | 255 | 41 | 0 | 1 | 255 | 1 | 255 | 1,01E-144 | 441 | 99 | BAC0609\|modA\|sp\|P37329\|MODA_ECOLI |
| 16294_chromosome | modB | *Phytobacter ursingii* | Pu-PT2 | | DLAFFL_01245 | BAC0610\|modB\|sp\|P0AF01\|MODB_ECOLI | 92.14 | 229 | 18 | 0 | 1 | 229 | 1 | 229 | 2.25e-140 | 387 | 100 | BAC0610\|modB\|sp\|P0AF01\|MODB_ECOLI |
| 16294_chromosome | modC | *Phytobacter ursingii* | Pu-PT2 | | DLAFFL_01246 | BAC0611\|modC\|sp\|P09833\|MODC_ECOLI | 86.08 | 352 | 49 | 0 | 1 | 352 | 1 | 352 | 0 | 587 | 100 | BAC0611\|modC\|sp\|P09833\|MODC_ECOLI |
| 16294_chromosome | nfsA | *Phytobacter ursingii* | Pu-PT2 | | DLAFFL_02493 | BAC0540\|nfsA\|sp\|P17117\|NFSA_ECOLI | 82.083 | 240 | 43 | 0 | 1 | 240 | 1 | 240 | 1,59E-129 | 402 | 100 | BAC0540\|nfsA\|sp\|P17117\|NFSA_ECOLI |
| 16294_chromosome | nikA | *Phytobacter ursingii* | Pu-PT2 | | DLAFFL_04409 | BAC0270\|nikA\|sp\|P33590\|NIKA_ECOLI | 81.071 | 523 | 99 | 0 | 1 | 523 | 2 | 524 | 0 | 898 | 100 | BAC0270\|nikA\|sp\|P33590\|NIKA_ECOLI |
| 16294_chromosome | nikB | *Phytobacter ursingii* | Pu-PT2 | | DLAFFL_04408 | BAC0271\|nikB\|sp\|P33591\|NIKB_ECOLI | 83.706 | 313 | 51 | 0 | 1 | 313 | 1 | 313 | 0 | 546 | 99 | BAC0271\|nikB\|sp\|P33591\|NIKB_ECOLI |
| 16294_chromosome | nikC | *Phytobacter ursingii* | Pu-PT2 | | DLAFFL_04407 | BAC0272\|nikC\|sp\|P0AFA9\|NIKC_ECOLI | 85.199 | 277 | 41 | 0 | 1 | 277 | 1 | 277 | 9.89e-164 | 451 | 100 | BAC0272\|nikC\|sp\|P0AFA9\|NIKC_ECOLI |
| 16294_chromosome | nikR | *Phytobacter ursingii* | Pu-PT2 | | DLAFFL_04404 | BAC0275\|nikR\|sp\|P0A6Z6\|NIKR_ECOLI | 84.848 | 132 | 20 | 0 | 1 | 132 | 1 | 132 | 3.37e-71 | 206 | 89 | BAC0275\|nikR\|sp\|P0A6Z6\|NIKR_ECOLI |
| 16294_chromosome | oqxA | *Phytobacter ursingii* | Pu-PT2 | | DLAFFL_00072 | BAC0294\|oqxA\|tr\|Q69HW3\|Q69HW3_ECOL | 90.793 | 391 | 36 | 0 | 1 | 391 | 1 | 391 | 0 | 690 | 100 | BAC0294\|oqxA\|tr\|Q69HW3\|Q69HW3_ECOLX |
| 16294_chromosome | oqxB | *Phytobacter ursingii* | Pu-PT2 | | DLAFFL_00073 | BAC0295\|oqxB\|tr\|Q69HW2\|Q69HW2_ECOL | 97.143 | 1050 | 30 | 0 | 1 | 1050 | 1 | 1050 | 0 | 2064 | 100 | BAC0295\|oqxB\|tr\|Q69HW2\|Q69HW2_ECOLX |
| 16294_chromosome | ostA/lptD | *Phytobacter ursingii* | Pu-PT2 | | DLAFFL_03889 | BAC0296\|ostA/lptD\|sp\|P31554\|LPTD_ECOL | 82.015 | 784 | 137 | 3 | 9 | 788 | 1 | 784 | 0 | 1364 | 99 | BAC0296\|ostA/lptD\|sp\|P31554\|LPTD_ECOLI |
| 16294_chromosome | oxyRkp | *Phytobacter ursingii* | Pu-PT2 | | DLAFFL_03034 | BAC0536\|oxyRkp\|tr\|C4WZN6\|C4WZN6_KLE | 97.705 | 305 | 7 | 0 | 1 | 305 | 1 | 305 | 0 | 611 | 100 | BAC0536\|oxyRkp\|tr\|C4WZN6\|C4WZN6_KLE |
| 16294_chromosome | phoB | *Phytobacter ursingii* | Pu-PT2 | | DLAFFL_02722 | BAC0530\|phoB\|tr\|C4X6T6\|C4X6T6_KLEPN | 90.991 | 222 | 20 | 0 | 1 | 222 | 15 | 236 | 3,26E-136 | 417 | 99 | BAC0530\|phoB\|tr\|C4X6T6\|C4X6T6_KLEPN |
| 16294_chromosome | phoR | *Phytobacter ursingii* | Pu-PT2 | | DLAFFL_02721 | BAC0531\|phoR\|tr\|C4X6T5\|C4X6T5_KLEPN | 80.913 | 482 | 91 | 1 | 1 | 481 | 1 | 482 | 0 | 830 | 99 | BAC0531\|phoR\|tr\|C4X6T5\|C4X6T5_KLEPN |
| 16294_chromosome | pitA | *Phytobacter ursingii* | Pu-PT2 | | DLAFFL_02273 | BAC0312\|pitA\|sp\|P0AFJ7\|PITA_ECOLI | 85.972 | 499 | 69 | 1 | 1 | 498 | 1 | 499 | 0 | 848 | 100 | BAC0312\|pitA\|sp\|P0AFJ7\|PITA_ECOLI |
| 16294_chromosome | pstA | *Phytobacter ursingii* | Pu-PT2 | | DLAFFL_04117 | BAC0315\|pstA\|sp\|P07654\|PSTA_ECOLI | 90.847 | 295 | 27 | 0 | 1 | 295 | 1 | 295 | 0 | 538 | 100 | BAC0315\|pstA\|sp\|P07654\|PSTA_ECOLI |
| 16294_chromosome | pstB | *Phytobacter ursingii* | Pu-PT2 | | DLAFFL_04118 | BAC0316\|pstB\|sp\|P0AAH0\|PSTB_ECOLI | 97.276 | 257 | 7 | 0 | 1 | 257 | 1 | 257 | 0 | 526 | 100 | BAC0316\|pstB\|sp\|P0AAH0\|PSTB_ECOLI |
| 16294_chromosome | pstC | *Phytobacter ursingii* | Pu-PT2 | | DLAFFL_04116 | BAC0317\|pstC\|sp\|P0AGH8\|PSTC_ECOLI | 94.671 | 319 | 17 | 0 | 1 | 319 | 1 | 319 | 0 | 593 | 100 | BAC0317\|pstC\|sp\|P0AGH8\|PSTC_ECOLI |
| 16294_chromosome | pstS | *Phytobacter ursingii* | Pu-PT2 | | DLAFFL_04115 | BAC0318\|pstS\|sp\|P0AG82\|PSTS_ECOLI | 87.861 | 346 | 42 | 0 | 1 | 346 | 1 | 346 | 0 | 602 | 100 | BAC0318\|pstS\|sp\|P0AG82\|PSTS_ECOLI |
| 16294_chromosome | rcnR/yohL | *Phytobacter ursingii* | Pu-PT2 | | DLAFFL_03166 | BAC0332\|rcnR/yohL\|sp\|P64530\|RCNR_EC | 87.778 | 90 | 11 | 0 | 1 | 90 | 1 | 90 | 2,35E-39 | 161 | 100 | BAC0332\|rcnR/yohL\|sp\|P64530\|RCNR_ECOL |
| 16294_chromosome | robA | *Phytobacter ursingii* | Pu-PT2 | | DLAFFL_03826 | BAC0334\|robA\|sp\|P0ACI0\|ROB_ECOLI | 82.007 | 289 | 52 | 0 | 1 | 289 | 1 | 289 | 0 | 498 | 100 | BAC0334\|robA\|sp\|P0ACI0\|ROB_ECOLI |
| 16294_chromosome | rpoS | *Phytobacter ursingii* | Pu-PT2 | | DLAFFL_02099 | BAC0335\|rpoS\|sp\|P35540\|RPOS_SHIFL | 98.788 | 330 | 4 | 0 | 1 | 330 | 1 | 330 | 0 | 652 | 100 | BAC0335\|rpoS\|sp\|P35540\|RPOS_SHIFL |
| 16294_chromosome | smdA | *Phytobacter ursingii* | Pu-PT2 | | DLAFFL_04022 | BAC0353\|smdA\|tr\|A7VN01\|A7VN01_SERMA | 81.431 | 587 | 109 | 0 | 1 | 587 | 1 | 587 | 0 | 954 | 100 | BAC0353\|smdA\|tr\|A7VN01\|A7VN01_SERMA |
| 16294_chromosome | sodA | *Phytobacter ursingii* | Pu-PT2 | | DLAFFL_02974 | BAC0368\|sodA\|sp\|P00448\|SODM_ECOLI | 96.602 | 206 | 7 | 0 | 1 | 206 | 1 | 206 | 5,55E-137 | 415 | 100 | BAC0368\|sodA\|sp\|P00448\|SODM_ECOLI |
| 16294_chromosome | sodB | *Phytobacter ursingii* | Pu-PT2 | | DLAFFL_02878 | BAC0707\|sodB\|sp\|P0AGD3\|SODF_ECOLI | 90.674 | 193 | 18 | 0 | 1 | 193 | 1 | 193 | 4.61e-133 | 366 | 100 | BAC0707\|sodB\|sp\|P0AGD3\|SODF_ECOLI |
| 16294_chromosome | soxR | *Phytobacter ursingii* | Pu-PT2 | | DLAFFL_05137 | BAC0370\|soxR\|sp\|P0ACS2\|SOXR_ECOLI | 90.132 | 152 | 15 | 0 | 1 | 152 | 1 | 152 | 3.24e-102 | 285 | 100 | BAC0370\|soxR\|sp\|P0ACS2\|SOXR_ECOLI |
| 16294_chromosome | soxS | *Phytobacter ursingii* | Pu-PT2 | | DLAFFL_05136 | BAC0371\|soxS\|sp\|P0A9E2\|SOXS_ECOLI | 90.476 | 105 | 10 | 0 | 1 | 105 | 1 | 105 | 4.9e-69 | 197 | 98 | BAC0371\|soxS\|sp\|P0A9E2\|SOXS_ECOLI |
| 16294_chromosome | sugE | *Phytobacter ursingii* | Pu-PT2 | | DLAFFL_00982 | BAC0378\|sugE\|sp\|P69937\|SUGE_ECOLI | 86.538 | 104 | 14 | 0 | 1 | 104 | 1 | 104 | 1.65e-58 | 171 | 99 | BAC0378\|sugE\|sp\|P69937\|SUGE_ECOLI |
| 16294_chromosome | tolC | *Phytobacter ursingii* | Pu-PT2 | | DLAFFL_01935 | BAC0393\|tolC\|sp\|P02930\|TOLC_ECOLI | 86.777 | 484 | 60 | 2 | 1 | 480 | 1 | 484 | 0 | 823 | 99 | BAC0393\|tolC\|sp\|P02930\|TOLC_ECOLI |
| 16294_chromosome | ychH | *Phytobacter ursingii* | Pu-PT2 | | DLAFFL_04697 | BAC0434\|ychH\|sp\|P0AB49\|YCHH_ECOLI | 86.957 | 92 | 11 | 1 | 1 | 91 | 1 | 92 | 1,89E-30 | 139 | 100 | BAC0434\|ychH\|sp\|P0AB49\|YCHH_ECOLI |
| 16294_chromosome | yieF | *Phytobacter ursingii* | Pu-PT2 | | DLAFFL_04124 | BAC0541\|yieF\|sp\|P0AGE6\|YIEF_ECOLI | 83.422 | 187 | 31 | 0 | 1 | 187 | 1 | 187 | 8,88E-103 | 327 | 99 | BAC0541\|yieF\|sp\|P0AGE6\|YIEF_ECOLI |
| 16294_chromosome | zntR/yhdM | *Phytobacter ursingii* | Pu-PT2 | | DLAFFL_02389 | BAC0462\|zntR/yhdM\|sp\|P0ACS5\|ZNTR_EC | 86.429 | 140 | 19 | 0 | 1 | 140 | 1 | 140 | 8.27e-91 | 255 | 99 | BAC0462\|zntR/yhdM\|sp\|P0ACS5\|ZNTR_ECO |
| 16294_chromosome | znuB/yebI | *Phytobacter ursingii* | Pu-PT2 | | DLAFFL_03633 | BAC0464\|znuB/yebI\|sp\|P39832\|ZNUB_ECO | 92.337 | 261 | 20 | 0 | 1 | 261 | 1 | 261 | 7,69E-158 | 475 | 100 | BAC0464\|znuB/yebI\|sp\|P39832\|ZNUB_ECOL |
| 16294_chromosome | znuC/yebM | *Phytobacter ursingii* | Pu-PT2 | | DLAFFL_03632 | BAC0465\|znuC/yebM\|sp\|P0A9X1\|ZNUC_EC | 88 | 250 | 30 | 0 | 1 | 250 | 1 | 250 | 6,78E-149 | 449 | 99 | BAC0465\|znuC/yebM\|sp\|P0A9X1\|ZNUC_EC |
| 16294_chromosome | zraR/hydH | *Phytobacter ursingii* | Pu-PT2 | | DLAFFL_02306 | BAC0467\|zraR/hydH\|sp\|P14375\|ZRAR_EC | 81.982 | 444 | 76 | 2 | 1 | 443 | 1 | 441 | 0 | 733 | 100 | BAC0467\|zraR/hydH\|sp\|P14375\|ZRAR_ECOL |
| 16294_chromosome | zupT/ygiE | *Phytobacter ursingii* | Pu-PT2 | | DLAFFL_01939 | BAC0469\|zupT/ygiE\|sp\|P0A8H3\|ZUPT_ECO | 88.803 | 259 | 27 | 1 | 1 | 259 | 1 | 257 | 9,10E-142 | 431 | 100 | BAC0469\|zupT/ygiE\|sp\|P0A8H3\|ZUPT_ECOL |
| 16294_chromosome | zur/yjbK | *Phytobacter ursingii* | Pu-PT2 | | DLAFFL_05119 | BAC0470\|zur/yjbK\|sp\|P0AC51\|ZUR_ECOLI | 88.304 | 171 | 20 | 0 | 1 | 171 | 1 | 171 | 1.9e-114 | 317 | 100 | BAC0470\|zur/yjbK\|sp\|P0AC51\|ZUR_ECOLI |
| 16346_plasmid_Isolated_20 | arsD | *Phytobacter diazotrophicus* | Pd-PT2 | 17 | EJLFPC_01 | BAC0033\|arsD\|sp\|P46003\|ARSD1_ECOLX | 84.167 | 120 | 19 | 0 | 1 | 120 | 1 | 120 | 1.61e-74 | 212 | 100 | BAC0033\|arsD\|sp\|P46003\|ARSD1_ECOLX |
| 16346_plasmid_Isolated_20 | arsR | *Phytobacter diazotrophicus* | Pd-PT2 | 17 | EJLFPC_02 | BAC0591\|arsR\|sp\|P52144\|ARSR2_ECOLX | 100 | 117 | 0 | 0 | 1 | 117 | 1 | 117 | 2.09e-84 | 237 | 100 | BAC0591\|arsR\|sp\|P52144\|ARSR2_ECOLX |
| 16346_plasmid_Isolated_26 | merF | *Phytobacter diazotrophicus* | Pd-PT2 | 17 | GMKPPO_04 | BAC0228\|merF\|tr\|Q2QCN0\|Q2QCN0_9PSE | 100 | 81 | 0 | 0 | 1 | 81 | 1 | 81 | 8,24E-40 | 159 | 100 | BAC0228\|merF\|tr\|Q2QCN0\|Q2QCN0_9PSED |
| 16346_plasmid_Isolated_26 | merP | *Phytobacter diazotrophicus* | Pd-PT2 | 17 | GMKPPO_03 | sp\|Q51770\|MERP_PSEFL | 100 | 91 | 0 | 0 | 1 | 91 | 1 | 91 | 4.01e-62 | 179 | 100 | sp\|Q51770\|MERP_PSEFL |
| 16346_plasmid_Isolated_26 | merR | *Phytobacter diazotrophicus* | Pd-PT2 | 17 | GMKPPO_01 | BAC0686\|merR\|sp\|P13111\|MERR_SERMA | 90.278 | 144 | 14 | 0 | 1 | 144 | 1 | 144 | 4.21e-97 | 271 | 100 | BAC0686\|merR\|sp\|P13111\|MERR_SERMA |
| 16346_plasmid_Isolated_26 | merT | *Phytobacter diazotrophicus* | Pd-PT2 | 17 | GMKPPO_02 | sp\|Q51769\|MERT_PSEFL | 99.138 | 116 | 1 | 0 | 1 | 116 | 1 | 116 | 4,95E-63 | 223 | 100 | sp\|Q51769\|MERT_PSEFL |
| 16346_chromosome | acrA | *Phytobacter diazotrophicus* | Pd-PT2 | | AIPHEM_02177 | BAC0005\|acrA\|sp\|P0AE06\|ACRA_ECOLI | 84.171 | 398 | 62 | 1 | 1 | 398 | 1 | 397 | 0 | 642 | 100 | BAC0005\|acrA\|sp\|P0AE06\|ACRA_ECOLI |
| 16346_chromosome | acrB | *Phytobacter diazotrophicus* | Pd-PT2 | | AIPHEM_02176 | BAC0006\|acrB\|sp\|P31224\|ACRB_ECOLI | 89.323 | 1049 | 112 | 0 | 1 | 1049 | 1 | 1049 | 0 | 1909 | 100 | BAC0006\|acrB\|sp\|P31224\|ACRB_ECOLI |
| 16346_chromosome | acrD | *Phytobacter diazotrophicus* | Pd-PT2 | | AIPHEM_04744 | BAC0563\|acrD\|tr\|Q8ZN77\|Q8ZN77_SALTY | 90.821 | 1035 | 95 | 0 | 1 | 1035 | 1 | 1035 | 0 | 1950 | 99 | BAC0563\|acrD\|tr\|Q8ZN77\|Q8ZN77_SALTY |
| 16346_chromosome | actP/yjcG | *Phytobacter diazotrophicus* | Pd-PT2 | | AIPHEM_04031 | BAC0564\|actP/yjcG\|sp\|P32705\|ACTP_ECOL | 90.893 | 549 | 50 | 0 | 1 | 549 | 1 | 549 | 0 | 1010 | 100 | BAC0564\|actP/yjcG\|sp\|P32705\|ACTP_ECOLI |
| 16346_chromosome | arsB | *Phytobacter diazotrophicus* | Pd-PT2 | | AIPHEM_00087 | BAC0577\|arsB\|sp\|P74985\|ARSB_YEREN | 90.676 | 429 | 40 | 0 | 1 | 429 | 1 | 429 | 0 | 767 | 100 | BAC0577\|arsB\|sp\|P74985\|ARSB_YEREN |
| 16346_chromosome | arsC | *Phytobacter diazotrophicus* | Pd-PT2 | | AIPHEM_00088 | BAC0584\|arsC\|sp\|O50595\|ARSC_ACIMA | 83.688 | 141 | 23 | 0 | 1 | 141 | 1 | 141 | 8.91e-92 | 258 | 100 | BAC0584\|arsC\|sp\|O50595\|ARSC_ACIMA |
| 16346_chromosome | arsC | *Phytobacter diazotrophicus* | Pd-PT2 | | AIPHEM_00790 | BAC0584\|arsC\|sp\|O50595\|ARSC_ACIMA | 92.199 | 141 | 11 | 0 | 1 | 141 | 1 | 141 | 1,37E-79 | 267 | 100 | BAC0584\|arsC\|sp\|O50595\|ARSC_ACIMA |
| 16346_chromosome | arsH | *Phytobacter diazotrophicus* | Pd-PT2 | | AIPHEM_00085 | BAC0034\|arsH\|tr\|E8PS81\|E8PS81_YERPE | 91.81 | 232 | 19 | 0 | 1 | 232 | 1 | 232 | 2.06e-164 | 449 | 100 | BAC0034\|arsH\|tr\|E8PS81\|E8PS81_YERPE |
| 16346_chromosome | arsR | *Phytobacter diazotrophicus* | Pd-PT2 | | AIPHEM_00086 | BAC0588\|arsR\|tr\|P74986\|P74986_YEREN | 82.178 | 101 | 17 | 1 | 1 | 100 | 1 | 101 | 6.64e-59 | 172 | 94 | BAC0588\|arsR\|tr\|P74986\|P74986_YEREN |
| 16346_chromosome | baeR | *Phytobacter diazotrophicus* | Pd-PT2 | | AIPHEM_01615 | BAC0039\|baeR\|sp\|P69228\|BAER_ECOLI | 93.333 | 240 | 16 | 0 | 1 | 240 | 1 | 240 | 2,21E-152 | 459 | 100 | BAC0039\|baeR\|sp\|P69228\|BAER_ECOLI |
| 16346_chromosome | bcr | *Phytobacter diazotrophicus* | Pd-PT2 | | AIPHEM_03764 | BAC0041\|bcr\|sp\|P28246\|BCR_ECOLI | 85.859 | 396 | 56 | 0 | 1 | 396 | 1 | 396 | 0 | 661 | 99 | BAC0041\|bcr\|sp\|P28246\|BCR_ECOLI |
| 16346_chromosome | bhsA/ycfR/com | *Phytobacter diazotrophicus* | Pd-PT2 | | AIPHEM_01275 | BAC0049\|bhsA/ycfR/comC\|sp\|P0AB40\|BHSA | 80 | 85 | 17 | 0 | 1 | 85 | 1 | 85 | 3,83E-31 | 140 | 100 | BAC0049\|bhsA/ycfR/comC\|sp\|P0AB40\|BHSA_ |
| 16346_chromosome | chrA | *Phytobacter diazotrophicus* | Pd-PT2 | | AIPHEM_00707 | tr\|A0ABN6LZT4\|A0ABN6LZT4_9ENTR | 100 | 458 | 0 | 0 | 1 | 458 | 2 | 459 | 0 | 899 | 100 | tr\|A0ABN6LZT4\|A0ABN6LZT4_9ENTR |
| 16346_chromosome | chrB | *Phytobacter diazotrophicus* | Pd-PT2 | | AIPHEM_00708 | tr\|A0ABN6LZX9\|A0ABN6LZX9_9ENTR | 100 | 325 | 0 | 0 | 1 | 325 | 1 | 325 | 0 | 665 | 100 | tr\|A0ABN6LZX9\|A0ABN6LZX9_9ENTR |
| 16346_chromosome | copA | *Phytobacter diazotrophicus* | Pd-PT2 | | AIPHEM_02198 | BAC0725\|copA\|sp\|Q59385\|COPA_ECOLI | 84.772 | 834 | 126 | 1 | 1 | 833 | 1 | 834 | 0 | 1390 | 100 | BAC0725\|copA\|sp\|Q59385\|COPA_ECOLI |
| 16346_chromosome | corA | *Phytobacter diazotrophicus* | Pd-PT2 | | AIPHEM_03448 | BAC0641\|corA\|sp\|P0A2R8\|CORA_SALTY | 95.253 | 316 | 15 | 0 | 1 | 316 | 1 | 316 | 0 | 616 | 100 | BAC0641\|corA\|sp\|P0A2R8\|CORA_SALTY |
| 16346_chromosome | corC | *Phytobacter diazotrophicus* | Pd-PT2 | | AIPHEM_03650 | BAC0088\|corC\|sp\|P0A2L3\|CORC_SALTY | 93.493 | 292 | 18 | 1 | 1 | 291 | 1 | 292 | 0 | 526 | 100 | BAC0088\|corC\|sp\|P0A2L3\|CORC_SALTY |
| 16346_chromosome | corD | *Phytobacter diazotrophicus* | Pd-PT2 | | AIPHEM_05508 | BAC0644\|corD\|sp\|Q56017\|APAG_SALTY | 85.6 | 125 | 18 | 0 | 1 | 125 | 1 | 125 | 1,25E-61 | 221 | 100 | BAC0644\|corD\|sp\|Q56017\|APAG_SALTY |
| 16346_chromosome | cpxA | *Phytobacter diazotrophicus* | Pd-PT2 | | AIPHEM_05068 | BAC0532\|cpxA\|tr\|C4WZK5\|C4WZK5_KLEPN | 94.53 | 457 | 25 | 0 | 1 | 457 | 1 | 457 | 0 | 822 | 100 | BAC0532\|cpxA\|tr\|C4WZK5\|C4WZK5_KLEPN |
| 16346_chromosome | cpxR | *Phytobacter diazotrophicus* | Pd-PT2 | | AIPHEM_05067 | BAC0533\|cpxR\|tr\|C4WZK6\|C4WZK6_KLEPN | 96.121 | 232 | 9 | 0 | 1 | 232 | 1 | 232 | 4.62e-155 | 425 | 100 | BAC0533\|cpxR\|tr\|C4WZK6\|C4WZK6_KLEPN |
| 16346_chromosome | cueR/ybbI | *Phytobacter diazotrophicus* | Pd-PT2 | | AIPHEM_02199 | BAC0105\|cueR/ybbI\|sp\|P0A9G4\|CUER_EC | 84.328 | 134 | 21 | 0 | 1 | 134 | 1 | 134 | 2.51e-86 | 243 | 97 | BAC0105\|cueR/ybbI\|sp\|P0A9G4\|CUER_ECO |
| 16346_chromosome | cutA | *Phytobacter diazotrophicus* | Pd-PT2 | | AIPHEM_00032 | BAC0113\|cutA\|sp\|P69488\|CUTA_ECOLI | 80.392 | 102 | 20 | 0 | 6 | 107 | 11 | 112 | 8.94e-61 | 177 | 95 | BAC0113\|cutA\|sp\|P69488\|CUTA_ECOLI |
| 16346_chromosome | cutE/lnt | *Phytobacter diazotrophicus* | Pd-PT2 | | AIPHEM_03649 | BAC0115\|cutE/lnt\|sp\|P23930\|LNT_ECOLI | 83.203 | 512 | 86 | 0 | 1 | 512 | 1 | 512 | 0 | 880 | 100 | BAC0115\|cutE/lnt\|sp\|P23930\|LNT_ECOLI |
| 16346_chromosome | dsbA | *Phytobacter diazotrophicus* | Pd-PT2 | | AIPHEM_03514 | BAC0136\|dsbA\|sp\|P0AEG4\|DSBA_ECOLI | 80.769 | 208 | 39 | 1 | 1 | 207 | 1 | 208 | 3,51E-114 | 360 | 100 | BAC0136\|dsbA\|sp\|P0AEG4\|DSBA_ECOLI |
| 16346_chromosome | dsbB | *Phytobacter diazotrophicus* | Pd-PT2 | | AIPHEM_01145 | BAC0137\|dsbB\|sp\|P0A6M2\|DSBB_ECOLI | 82.955 | 176 | 30 | 0 | 1 | 176 | 1 | 176 | 1.18e-112 | 313 | 100 | BAC0137\|dsbB\|sp\|P0A6M2\|DSBB_ECOLI |
| 16346_chromosome | dsbC | *Phytobacter diazotrophicus* | Pd-PT2 | | AIPHEM_01857 | BAC0138\|dsbC\|sp\|P0AEG6\|DSBC_ECOLI | 82.278 | 237 | 41 | 1 | 1 | 237 | 1 | 236 | 1.87e-149 | 411 | 100 | BAC0138\|dsbC\|sp\|P0AEG6\|DSBC_ECOLI |
| 16346_chromosome | emmdR | *Phytobacter diazotrophicus* | Pd-PT2 | | AIPHEM_02609 | BAC0146\|emmdR\|tr\|D5CJ69\|D5CJ69_ENTC | 89.542 | 459 | 48 | 0 | 1 | 459 | 1 | 459 | 0 | 825 | 99 | BAC0146\|emmdR\|tr\|D5CJ69\|D5CJ69_ENTCC |
| 16346_chromosome | emrA | *Phytobacter diazotrophicus* | Pd-PT2 | | AIPHEM_04619 | BAC0147\|emrA\|sp\|P27303\|EMRA_ECOLI | 83.077 | 390 | 66 | 0 | 1 | 390 | 1 | 390 | 0 | 659 | 100 | BAC0147\|emrA\|sp\|P27303\|EMRA_ECOLI |
| 16346_chromosome | emrB | *Phytobacter diazotrophicus* | Pd-PT2 | | AIPHEM_04620 | BAC0148\|emrB\|sp\|P0AEJ0\|EMRB_ECOLI | 94.024 | 502 | 30 | 0 | 1 | 502 | 1 | 502 | 0 | 939 | 98 | BAC0148\|emrB\|sp\|P0AEJ0\|EMRB_ECOLI |
| 16346_chromosome | emrD | *Phytobacter diazotrophicus* | Pd-PT2 | | AIPHEM_02068 | BAC0149\|emrD\|sp\|P31442\|EMRD_ECOLI | 82.564 | 390 | 68 | 0 | 1 | 390 | 1 | 390 | 0 | 567 | 94 | BAC0149\|emrD\|sp\|P31442\|EMRD_ECOLI |
| 16346_chromosome | emrR | *Phytobacter diazotrophicus* | Pd-PT2 | | AIPHEM_04618 | BAC0559\|emrR\|sp\|P0ACR9\|MPRA_ECOLI | 91.429 | 175 | 15 | 0 | 1 | 175 | 1 | 175 | 1,52E-105 | 335 | 99 | BAC0559\|emrR\|sp\|P0ACR9\|MPRA_ECOLI |

| | | | | | | | | | | | | | | | | | |
|---|---|---|---|---|---|---|---|---|---|---|---|---|---|---|---|---|---|
| 16346_chromosome | fabI | *Phytobacter diazotrophicus* | Pd-PT2 | AIPHEM_00345 | BAC0156\|fabI\|sp\|P0AEK4\|FABI_ECOLI | 93.893 | 262 | 16 | 0 | 1 | 262 | 1 | 262 | 0 | 510 | 100 | BAC0156\|fabI\|sp\|P0AEK4\|FABI_ECOLI |
| 16346_chromosome | fieF/yiip | *Phytobacter diazotrophicus* | Pd-PT2 | AIPHEM_05065 | BAC0167\|fieF/yiip\|sp\|P69380\|FIEF_ECOLI | 88.356 | 292 | 34 | 0 | 1 | 292 | 1 | 292 | 0 | 516 | 99 | BAC0167\|fieF/yiip\|sp\|P69380\|FIEF_ECOLI |
| 16346_chromosome | glpF | *Phytobacter diazotrophicus* | Pd-PT2 | AIPHEM_05052 | BAC0181\|glpF\|sp\|P0AER0\|GLPF_ECOLI | 89.362 | 282 | 29 | 1 | 1 | 282 | 1 | 281 | 0 | 515 | 100 | BAC0181\|glpF\|sp\|P0AER0\|GLPF_ECOLI |
| 16346_chromosome | ibpA | *Phytobacter diazotrophicus* | Pd-PT2 | AIPHEM_02078 | BAC0194\|ibpA\|sp\|P0C054\|IBPA_ECOLI | 94.161 | 137 | 8 | 0 | 1 | 137 | 1 | 137 | 9,34E-80 | 265 | 100 | BAC0194\|ibpA\|sp\|P0C054\|IBPA_ECOLI |
| 16346_chromosome | ibpB | *Phytobacter diazotrophicus* | Pd-PT2 | AIPHEM_02077 | BAC0195\|ibpB\|sp\|P0C058\|IBPB_ECOLI | 80.986 | 142 | 27 | 0 | 1 | 142 | 1 | 142 | 2,54E-70 | 244 | 100 | BAC0195\|ibpB\|sp\|P0C058\|IBPB_ECOLI |
| 16346_chromosome | iclR | *Phytobacter diazotrophicus* | Pd-PT2 | AIPHEM_03389 | BAC0196\|iclR\|sp\|P16528\|ICLR_ECOLI | 87.591 | 274 | 34 | 0 | 1 | 274 | 1 | 274 | 0 | 497 | 99 | BAC0196\|iclR\|sp\|P16528\|ICLR_ECOLI |
| 16346_chromosome | kexD | *Phytobacter diazotrophicus* | Pd-PT2 | AIPHEM_02900 | BAC0492\|kexD\|tr\|A6TA71\|A6TA71_KLEP7 | 86.017 | 1037 | 145 | 0 | 1 | 1037 | 1 | 1037 | 0 | 1835 | 99 | BAC0492\|kexD\|tr\|A6TA71\|A6TA71_KLEP7 |
| 16346_chromosome | kpnE | *Phytobacter diazotrophicus* | Pd-PT2 | AIPHEM_00810 | BAC0476\|kpnE\|tr\|C4X7Z3\|C4X7Z3_KLEPN | 81.667 | 120 | 22 | 0 | 1 | 120 | 1 | 120 | 1.63e-65 | 189 | 100 | BAC0476\|kpnE\|tr\|C4X7Z3\|C4X7Z3_KLEPN |
| 16346_chromosome | kpnF | *Phytobacter diazotrophicus* | Pd-PT2 | AIPHEM_00811 | BAC0477\|kpnF\|tr\|C4X7Z4\|C4X7Z4_KLEPN | 83.486 | 109 | 18 | 0 | 1 | 109 | 1 | 109 | 6.4e-63 | 182 | 100 | BAC0477\|kpnF\|tr\|C4X7Z4\|C4X7Z4_KLEPN |
| 16346_chromosome | kpnO | *Phytobacter diazotrophicus* | Pd-PT2 | AIPHEM_03746 | BAC0529\|kpnO\|tr\|C4XBC3\|C4XBC3_KLEPN | 82.667 | 375 | 53 | 3 | 1 | 373 | 1 | 365 | 0 | 607 | 100 | BAC0529\|kpnO\|tr\|C4XBC3\|C4XBC3_KLEPN |
| 16346_chromosome | marA | *Phytobacter diazotrophicus* | Pd-PT2 | AIPHEM_00154 | BAC0560\|marA\|sp\|P0ACH5\|MARA_ECOLI | 92.126 | 127 | 10 | 0 | 1 | 127 | 1 | 127 | 2,63E-71 | 245 | 100 | BAC0560\|marA\|sp\|P0ACH5\|MARA_ECOLI |
| 16346_chromosome | marR | *Phytobacter diazotrophicus* | Pd-PT2 | AIPHEM_00155 | BAC0561\|marR\|sp\|P27245\|MARR_ECOLI | 87.5 | 144 | 18 | 0 | 11 | 154 | 1 | 144 | 5,68E-79 | 266 | 94 | BAC0561\|marR\|sp\|P27245\|MARR_ECOLI |
| 16346_chromosome | mdfA/cmr | *Phytobacter diazotrophicus* | Pd-PT2 | AIPHEM_01752 | BAC0208\|mdfA/cmr\|sp\|P0AEY8\|MDFA_ECO | 87.286 | 409 | 52 | 0 | 1 | 409 | 1 | 409 | 0 | 716 | 99 | BAC0208\|mdfA/cmr\|sp\|P0AEY8\|MDFA_ECOL |
| 16346_chromosome | mdtB/yegN | *Phytobacter diazotrophicus* | Pd-PT2 | AIPHEM_01619 | BAC0211\|mdtB/yegN\|sp\|P76398\|MDTB_ECO | 90.288 | 1040 | 101 | 0 | 1 | 1040 | 1 | 1040 | 0 | 1839 | 100 | BAC0211\|mdtB/yegN\|sp\|P76398\|MDTB_ECO |
| 16346_chromosome | mdtC/yegO | *Phytobacter diazotrophicus* | Pd-PT2 | AIPHEM_01618 | BAC0212\|mdtC/yegO\|sp\|P76399\|MDTC_EC | 89.756 | 1025 | 105 | 0 | 1 | 1025 | 1 | 1025 | 0 | 1823 | 100 | BAC0212\|mdtC/yegO\|sp\|P76399\|MDTC_ECO |
| 16346_chromosome | mdtG/yceE | *Phytobacter diazotrophicus* | Pd-PT2 | AIPHEM_01214 | BAC0215\|mdtG/yceE\|sp\|P25744\|MDTG_EC | 83.168 | 404 | 68 | 0 | 2 | 405 | 5 | 408 | 0 | 660 | 99 | BAC0215\|mdtG/yceE\|sp\|P25744\|MDTG_ECO |
| 16346_chromosome | mdtK/ydhE | *Phytobacter diazotrophicus* | Pd-PT2 | AIPHEM_03000 | BAC0218\|mdtK/ydhE\|sp\|P37340\|MDTK_ECO | 89.059 | 457 | 50 | 0 | 1 | 457 | 1 | 457 | 0 | 813 | 100 | BAC0218\|mdtK/ydhE\|sp\|P37340\|MDTK_ECO |
| 16346_chromosome | mgtA | *Phytobacter diazotrophicus* | Pd-PT2 | AIPHEM_04291 | BAC0087\|mgtA\|sp\|P0ABB8\|ATMA_ECOLI | 85.128 | 901 | 131 | 1 | 1 | 901 | 1 | 898 | 0 | 1600 | 100 | BAC0087\|mgtA\|sp\|P0ABB8\|ATMA_ECOLI |
| 16346_chromosome | mntH/yfeP | *Phytobacter diazotrophicus* | Pd-PT2 | AIPHEM_04423 | BAC0251\|mntH/yfeP\|sp\|P0A769\|MNTH_ECO | 90.291 | 412 | 40 | 0 | 1 | 412 | 1 | 412 | 0 | 731 | 100 | BAC0251\|mntH/yfeP\|sp\|P0A769\|MNTH_ECO |
| 16346_chromosome | mntP/yebN | *Phytobacter diazotrophicus* | Pd-PT2 | AIPHEM_00933 | BAC0252\|mntP/yebN\|sp\|P76264\|MNTP_ECO | 82.258 | 186 | 33 | 0 | 1 | 186 | 1 | 186 | 8.51e-113 | 315 | 99 | BAC0252\|mntP/yebN\|sp\|P76264\|MNTP_ECO |
| 16346_chromosome | mntR | *Phytobacter diazotrophicus* | Pd-PT2 | AIPHEM_02876 | BAC0253\|mntR\|sp\|P0A9F1\|MNTR_ECOLI | 89.542 | 153 | 15 | 1 | 1 | 152 | 1 | 153 | 6,73E-81 | 269 | 97 | BAC0253\|mntR\|sp\|P0A9F1\|MNTR_ECOLI |
| 16346_chromosome | modA | *Phytobacter diazotrophicus* | Pd-PT2 | AIPHEM_00405 | BAC0609\|modA\|sp\|P37329\|MODA_ECOLI | 83.529 | 255 | 42 | 0 | 1 | 255 | 1 | 255 | 2,40E-144 | 441 | 99 | BAC0609\|modA\|sp\|P37329\|MODA_ECOLI |
| 16346_chromosome | modB | *Phytobacter diazotrophicus* | Pd-PT2 | AIPHEM_00406 | BAC0610\|modB\|sp\|P0AF01\|MODB_ECOLI | 91.703 | 229 | 19 | 0 | 1 | 229 | 1 | 229 | 1.23e-140 | 388 | 100 | BAC0610\|modB\|sp\|P0AF01\|MODB_ECOLI |
| 16346_chromosome | modC | *Phytobacter diazotrophicus* | Pd-PT2 | AIPHEM_00407 | BAC0611\|modC\|sp\|P09833\|MODC_ECOLI | 85.795 | 352 | 50 | 0 | 1 | 352 | 1 | 352 | 0 | 582 | 100 | BAC0611\|modC\|sp\|P09833\|MODC_ECOLI |
| 16346_chromosome | modE | *Phytobacter diazotrophicus* | Pd-PT2 | AIPHEM_00402 | BAC0608\|modE\|sp\|P0A9G8\|MODE_ECOLI | 82.443 | 262 | 46 | 0 | 1 | 262 | 1 | 262 | 6.65e-142 | 394 | 100 | BAC0608\|modE\|sp\|P0A9G8\|MODE_ECOLI |
| 16346_chromosome | ncrA | *Phytobacter diazotrophicus* | Pd-PT2 | AIPHEM_00712 | BAC0263\|ncrA\|tr\|Q06VT3\|Q06VT3_9BACT | 100 | 432 | 0 | 0 | 1 | 432 | 1 | 432 | 0 | 865 | 100 | BAC0263\|ncrA\|tr\|Q06VT3\|Q06VT3_9BACT |
| 16346_chromosome | ncrB | *Phytobacter diazotrophicus* | Pd-PT2 | AIPHEM_00713 | BAC0264\|ncrB\|tr\|Q06VT2\|Q06VT2_9BACT | 100 | 89 | 0 | 0 | 1 | 89 | 1 | 89 | 1.15e-61 | 177 | 100 | BAC0264\|ncrB\|tr\|Q06VT2\|Q06VT2_9BACT |
| 16346_chromosome | ncrC | *Phytobacter diazotrophicus* | Pd-PT2 | AIPHEM_00714 | BAC0265\|ncrC\|tr\|D5CKG5\|D5CKG5_ENTCC | 100 | 376 | 0 | 0 | 1 | 376 | 1 | 376 | 0 | 768 | 100 | BAC0265\|ncrC\|tr\|D5CKG5\|D5CKG5_ENTCC |
| 16346_chromosome | ncrY | *Phytobacter diazotrophicus* | Pd-PT2 | AIPHEM_00715 | BAC0266\|ncrY\|tr\|Q06VT0\|Q06VT0_9BACT | 100 | 136 | 0 | 0 | 1 | 136 | 5 | 140 | 1,67E-85 | 282 | 100 | BAC0266\|ncrY\|tr\|Q06VT0\|Q06VT0_9BACT |
| 16346_chromosome | nfsA | *Phytobacter diazotrophicus* | Pd-PT2 | AIPHEM_01737 | BAC0540\|nfsA\|sp\|P17117\|NFSA_ECOLI | 81.667 | 240 | 44 | 0 | 1 | 240 | 1 | 240 | 5,54E-129 | 397 | 100 | BAC0540\|nfsA\|sp\|P17117\|NFSA_ECOLI |
| 16346_chromosome | nikA | *Phytobacter diazotrophicus* | Pd-PT2 | AIPHEM_01183 | BAC0270\|nikA\|sp\|P33590\|NIKA_ECOLI | 80.88 | 523 | 100 | 0 | 1 | 523 | 2 | 524 | 0 | 899 | 100 | BAC0270\|nikA\|sp\|P33590\|NIKA_ECOLI |
| 16346_chromosome | nikB | *Phytobacter diazotrophicus* | Pd-PT2 | AIPHEM_01182 | BAC0271\|nikB\|sp\|P33591\|NIKB_ECOLI | 84.395 | 314 | 49 | 0 | 1 | 314 | 1 | 314 | 0 | 549 | 100 | BAC0271\|nikB\|sp\|P33591\|NIKB_ECOLI |
| 16346_chromosome | nikC | *Phytobacter diazotrophicus* | Pd-PT2 | AIPHEM_01181 | BAC0272\|nikC\|sp\|P0AFA9\|NIKC_ECOLI | 84.477 | 277 | 43 | 0 | 1 | 277 | 1 | 277 | 5.59e-163 | 449 | 100 | BAC0272\|nikC\|sp\|P0AFA9\|NIKC_ECOLI |
| 16346_chromosome | nikR | *Phytobacter diazotrophicus* | Pd-PT2 | AIPHEM_01178 | BAC0275\|nikR\|sp\|P0A6Z6\|NIKR_ECOLI | 82.576 | 132 | 23 | 0 | 1 | 132 | 1 | 132 | 1.74e-68 | 199 | 89 | BAC0275\|nikR\|sp\|P0A6Z6\|NIKR_ECOLI |
| 16346_chromosome | oqxA | *Phytobacter diazotrophicus* | Pd-PT2 | AIPHEM_02281 | BAC0294\|oqxA\|tr\|Q69HW3\|Q69HW3_ECOL | 90.537 | 391 | 37 | 0 | 1 | 391 | 1 | 391 | 0 | 683 | 100 | BAC0294\|oqxA\|tr\|Q69HW3\|Q69HW3_ECOLX |
| 16346_chromosome | oqxB | *Phytobacter diazotrophicus* | Pd-PT2 | AIPHEM_02280 | BAC0295\|oqxB\|tr\|Q69HW2\|Q69HW2_ECOL | 96.952 | 1050 | 32 | 0 | 1 | 1050 | 1 | 1050 | 0 | 2056 | 100 | BAC0295\|oqxB\|tr\|Q69HW2\|Q69HW2_ECOLX |
| 16346_chromosome | ostA/lptD | *Phytobacter diazotrophicus* | Pd-PT2 | AIPHEM_05504 | BAC0296\|ostA/lptD\|sp\|P31554\|LPTD_ECOLI | 81.783 | 785 | 138 | 4 | 9 | 789 | 1 | 784 | 0 | 1358 | 99 | BAC0296\|ostA/lptD\|sp\|P31554\|LPTD_ECOLI |
| 16346_chromosome | oxyRkp | *Phytobacter diazotrophicus* | Pd-PT2 | AIPHEM_05013 | BAC0536\|oxyRkp\|tr\|C4WZN6\|C4WZN6_KLE | 97.705 | 305 | 7 | 0 | 1 | 305 | 1 | 305 | 0 | 611 | 100 | BAC0536\|oxyRkp\|tr\|C4WZN6\|C4WZN6_KLEP |
| 16346_chromosome | pcoA | *Phytobacter diazotrophicus* | Pd-PT2 | AIPHEM_02628 | BAC0303\|pcoA\|sp\|Q47452\|PCOA_ECOLX | 100 | 605 | 0 | 0 | 1 | 605 | 1 | 605 | 0 | 1255 | 100 | BAC0303\|pcoA\|sp\|Q47452\|PCOA_ECOLX |
| 16346_chromosome | pcoB | *Phytobacter diazotrophicus* | Pd-PT2 | AIPHEM_02627 | BAC0304\|pcoB\|sp\|Q47453\|PCOB_ECOLX | 99.662 | 296 | 1 | 0 | 3 | 298 | 1 | 296 | 0 | 605 | 99 | BAC0304\|pcoB\|sp\|Q47453\|PCOB_ECOLX |
| 16346_chromosome | pcoC | *Phytobacter diazotrophicus* | Pd-PT2 | AIPHEM_02626 | BAC0305\|pcoC\|sp\|Q47454\|PCOC_ECOLX | 100 | 126 | 0 | 0 | 1 | 126 | 1 | 126 | 1,04E-75 | 256 | 100 | BAC0305\|pcoC\|sp\|Q47454\|PCOC_ECOLX |
| 16346_chromosome | pcoD | *Phytobacter diazotrophicus* | Pd-PT2 | AIPHEM_02625 | BAC0306\|pcoD\|sp\|Q47455\|PCOD_ECOLX | 100 | 309 | 0 | 0 | 1 | 309 | 1 | 309 | 0 | 612 | 100 | BAC0306\|pcoD\|sp\|Q47455\|PCOD_ECOLX |
| 16346_chromosome | pcoE | *Phytobacter diazotrophicus* | Pd-PT2 | AIPHEM_02622 | BAC0307\|pcoE\|sp\|Q47459\|PCOE_ECOLX | 90.972 | 144 | 13 | 0 | 1 | 144 | 1 | 144 | 1.94e-83 | 237 | 100 | BAC0307\|pcoE\|sp\|Q47459\|PCOE_ECOLX |
| 16346_chromosome | pcoR | *Phytobacter diazotrophicus* | Pd-PT2 | AIPHEM_02624 | BAC0308\|pcoR\|sp\|Q47456\|PCOR_ECOLX | 100 | 226 | 0 | 0 | 1 | 226 | 1 | 226 | 6,75E-153 | 457 | 100 | BAC0308\|pcoR\|sp\|Q47456\|PCOR_ECOLX |
| 16346_chromosome | pcoS | *Phytobacter diazotrophicus* | Pd-PT2 | AIPHEM_02623 | BAC0309\|pcoS\|sp\|Q47457\|PCOS_ECOLX | 98.712 | 466 | 6 | 0 | 1 | 466 | 1 | 466 | 0 | 945 | 100 | BAC0309\|pcoS\|sp\|Q47457\|PCOS_ECOLX |
| 16346_chromosome | phoB | *Phytobacter diazotrophicus* | Pd-PT2 | AIPHEM_01293 | BAC0530\|phoB\|tr\|C4X6T6\|C4X6T6_KLEPN | 90.991 | 222 | 20 | 0 | 1 | 222 | 15 | 236 | 3,26E-136 | 417 | 99 | BAC0530\|phoB\|tr\|C4X6T6\|C4X6T6_KLEPN |
| 16346_chromosome | phoR | *Phytobacter diazotrophicus* | Pd-PT2 | AIPHEM_01292 | BAC0531\|phoR\|tr\|C4X6T5\|C4X6T5_KLEPN | 81.59 | 478 | 87 | 1 | 1 | 477 | 5 | 482 | 0 | 827 | 99 | BAC0531\|phoR\|tr\|C4X6T5\|C4X6T5_KLEPN |
| 16346_chromosome | pitA | *Phytobacter diazotrophicus* | Pd-PT2 | AIPHEM_03495 | BAC0312\|pitA\|sp\|P0AFJ7\|PITA_ECOLI | 85.972 | 499 | 69 | 1 | 1 | 498 | 1 | 499 | 0 | 846 | 100 | BAC0312\|pitA\|sp\|P0AFJ7\|PITA_ECOLI |
| 16346_chromosome | pstA | *Phytobacter diazotrophicus* | Pd-PT2 | AIPHEM_02108 | BAC0315\|pstA\|sp\|P07654\|PSTA_ECOLI | 91.525 | 295 | 25 | 0 | 1 | 295 | 1 | 295 | 0 | 544 | 100 | BAC0315\|pstA\|sp\|P07654\|PSTA_ECOLI |
| 16346_chromosome | pstB | *Phytobacter diazotrophicus* | Pd-PT2 | AIPHEM_02107 | BAC0316\|pstB\|sp\|P0AAH0\|PSTB_ECOLI | 97.276 | 257 | 7 | 0 | 1 | 257 | 1 | 257 | 0 | 526 | 100 | BAC0316\|pstB\|sp\|P0AAH0\|PSTB_ECOLI |
| 16346_chromosome | pstC | *Phytobacter diazotrophicus* | Pd-PT2 | AIPHEM_02109 | BAC0317\|pstC\|sp\|P0AGH8\|PSTC_ECOLI | 94.984 | 319 | 16 | 0 | 1 | 319 | 1 | 319 | 0 | 594 | 100 | BAC0317\|pstC\|sp\|P0AGH8\|PSTC_ECOLI |
| 16346_chromosome | pstS | *Phytobacter diazotrophicus* | Pd-PT2 | AIPHEM_02110 | BAC0318\|pstS\|sp\|P0AG82\|PSTS_ECOLI | 87.861 | 346 | 42 | 0 | 1 | 346 | 1 | 346 | 0 | 602 | 100 | BAC0318\|pstS\|sp\|P0AG82\|PSTS_ECOLI |
| 16346_chromosome | rcnR/yohL | *Phytobacter diazotrophicus* | Pd-PT2 | AIPHEM_04563 | BAC0332\|rcnR/yohL\|sp\|P64530\|RCNR_ECO | 87.778 | 90 | 11 | 0 | 1 | 90 | 1 | 90 | 2,23E-39 | 161 | 100 | BAC0332\|rcnR/yohL\|sp\|P64530\|RCNR_ECOL |
| 16346_chromosome | robA | *Phytobacter diazotrophicus* | Pd-PT2 | AIPHEM_03418 | BAC0334\|robA\|sp\|P0ACI0\|ROB_ECOLI | 81.661 | 289 | 53 | 0 | 1 | 289 | 1 | 289 | 0 | 496 | 100 | BAC0334\|robA\|sp\|P0ACI0\|ROB_ECOLI |
| 16346_chromosome | rpoS | *Phytobacter diazotrophicus* | Pd-PT2 | AIPHEM_04104 | BAC0335\|rpoS\|sp\|P35540\|RPOS_SHIFL | 98.788 | 330 | 4 | 0 | 1 | 330 | 1 | 330 | 0 | 652 | 100 | BAC0335\|rpoS\|sp\|P35540\|RPOS_SHIFL |
| 16346_chromosome | silA | *Phytobacter diazotrophicus* | Pd-PT2 | AIPHEM_02635 | BAC0341\|silA\|sp\|Q9ZHC9\|SILA_SALTM | 99.237 | 1048 | 8 | 0 | 1 | 1048 | 1 | 1048 | 0 | 2106 | 100 | BAC0341\|silA\|sp\|Q9ZHC9\|SILA_SALTM |
| 16346_chromosome | silB | *Phytobacter diazotrophicus* | Pd-PT2 | AIPHEM_02636 | BAC0342\|silB\|sp\|Q9ZHD0\|SILB_SALTM | 96.977 | 430 | 13 | 0 | 1 | 430 | 1 | 430 | 0 | 862 | 100 | BAC0342\|silB\|sp\|Q9ZHD0\|SILB_SALTM |
| 16346_chromosome | silC | *Phytobacter diazotrophicus* | Pd-PT2 | AIPHEM_02638 | BAC0343\|silC\|sp\|Q9ZHD2\|SILC_SALTM | 99.349 | 461 | 3 | 0 | 1 | 461 | 1 | 461 | 0 | 931 | 100 | BAC0343\|silC\|sp\|Q9ZHD2\|SILC_SALTM |
| 16346_chromosome | silE | *Phytobacter diazotrophicus* | Pd-PT2 | AIPHEM_02641 | BAC0344\|silE\|sp\|Q9Z4N3\|SILE_SALTM | 92.308 | 143 | 11 | 0 | 1 | 143 | 1 | 143 | 6,07E-81 | 268 | 100 | BAC0344\|silE\|sp\|Q9Z4N3\|SILE_SALTM |
| 16346_chromosome | silF | *Phytobacter diazotrophicus* | Pd-PT2 | AIPHEM_02637 | tr\|R4WBT7\|R4WBT7_KLEPN | 99.145 | 117 | 1 | 0 | 1 | 117 | 1 | 117 | 1.41e-84 | 237 | 100 | tr\|R4WBT7\|R4WBT7_KLEPN |
| 16346_chromosome | silP | *Phytobacter diazotrophicus* | Pd-PT2 | AIPHEM_02633 | BAC0346\|silP\|sp\|Q9ZHC7\|SILP_SALTM | 96.324 | 816 | 27 | 2 | 1 | 815 | 11 | 824 | 0 | 1590 | 100 | BAC0346\|silP\|sp\|Q9ZHC7\|SILP_SALTM |
| 16346_chromosome | silR | *Phytobacter diazotrophicus* | Pd-PT2 | AIPHEM_02639 | BAC0347\|silR\|sp\|Q9ZHD3\|SILR_SALTM | 95.175 | 228 | 9 | 2 | 1 | 226 | 1 | 228 | 1,20E-138 | 424 | 100 | BAC0347\|silR\|sp\|Q9ZHD3\|SILR_SALTM |
| 16346_chromosome | silS | *Phytobacter diazotrophicus* | Pd-PT2 | AIPHEM_02640 | BAC0348\|silS\|sp\|Q9ZHD4\|SILS_SALTM | 93.737 | 495 | 27 | 3 | 1 | 491 | 1 | 495 | 0 | 932 | 100 | BAC0348\|silS\|sp\|Q9ZHD4\|SILS_SALTM |
| 16346_chromosome | smdA | *Phytobacter diazotrophicus* | Pd-PT2 | AIPHEM_02145 | BAC0353\|smdA\|tr\|A7VN01\|A7VN01_SERMA | 81.261 | 587 | 110 | 0 | 1 | 587 | 1 | 587 | 0 | 951 | 100 | BAC0353\|smdA\|tr\|A7VN01\|A7VN01_SERMA |
| 16346_chromosome | sodA | *Phytobacter diazotrophicus* | Pd-PT2 | AIPHEM_05072 | BAC0368\|sodA\|sp\|P00448\|SODM_ECOLI | 97.087 | 206 | 6 | 0 | 1 | 206 | 1 | 206 | 1,32E-136 | 417 | 100 | BAC0368\|sodA\|sp\|P00448\|SODM_ECOLI |
| 16346_chromosome | sodB | *Phytobacter diazotrophicus* | Pd-PT2 | AIPHEM_02989 | BAC0707\|sodB\|sp\|P0AGD3\|SODF_ECOLI | 90.674 | 193 | 18 | 0 | 1 | 193 | 1 | 193 | 2,05E-117 | 367 | 100 | BAC0707\|sodB\|sp\|P0AGD3\|SODF_ECOLI |
| 16346_chromosome | soxR | *Phytobacter diazotrophicus* | Pd-PT2 | AIPHEM_05282 | BAC0370\|soxR\|sp\|P0ACS2\|SOXR_ECOLI | 88.816 | 152 | 17 | 0 | 1 | 152 | 1 | 152 | 7,89E-86 | 281 | 100 | BAC0370\|soxR\|sp\|P0ACS2\|SOXR_ECOLI |
| 16346_chromosome | soxS | *Phytobacter diazotrophicus* | Pd-PT2 | AIPHEM_05283 | BAC0371\|soxS\|sp\|P0A9E2\|SOXS_ECOLI | 90.476 | 105 | 10 | 0 | 1 | 105 | 1 | 105 | 3.8e-69 | 197 | 98 | BAC0371\|soxS\|sp\|P0A9E2\|SOXS_ECOLI |
| 16346_chromosome | sugE | *Phytobacter diazotrophicus* | Pd-PT2 | AIPHEM_00073 | BAC0378\|sugE\|sp\|P69937\|SUGE_ECOLI | 87.5 | 104 | 13 | 0 | 1 | 104 | 1 | 104 | 3.32e-59 | 172 | 99 | BAC0378\|sugE\|sp\|P69937\|SUGE_ECOLI |
| 16346_chromosome | tolC | *Phytobacter diazotrophicus* | Pd-PT2 | AIPHEM_02515 | BAC0393\|tolC\|sp\|P02930\|TOLC_ECOLI | 86.57 | 484 | 61 | 2 | 1 | 480 | 1 | 484 | 0 | 823 | 99 | BAC0393\|tolC\|sp\|P02930\|TOLC_ECOLI |
| 16346_chromosome | ychH | *Phytobacter diazotrophicus* | Pd-PT2 | AIPHEM_00012 | BAC0434\|ychH\|sp\|P0AB49\|YCHH_ECOLI | 86.957 | 92 | 11 | 1 | 1 | 91 | 1 | 92 | 1,89E-30 | 139 | 100 | BAC0434\|ychH\|sp\|P0AB49\|YCHH_ECOLI |
| 16346_chromosome | yieF | *Phytobacter diazotrophicus* | Pd-PT2 | AIPHEM_02100 | BAC0541\|yieF\|sp\|P0AGE6\|YIEF_ECOLI | 86.631 | 187 | 25 | 0 | 1 | 187 | 1 | 187 | 2.62e-122 | 338 | 99 | BAC0541\|yieF\|sp\|P0AGE6\|YIEF_ECOLI |
| 16346_chromosome | zntR/yhdM | *Phytobacter diazotrophicus* | Pd-PT2 | AIPHEM_01431 | BAC0462\|zntR/yhdM\|sp\|P0ACS5\|ZNTR_EC | 86.861 | 137 | 18 | 0 | 1 | 137 | 1 | 137 | 9.85e-90 | 252 | 99 | BAC0462\|zntR/yhdM\|sp\|P0ACS5\|ZNTR_ECO |
| 16346_chromosome | znuB/yebI | *Phytobacter diazotrophicus* | Pd-PT2 | AIPHEM_00898 | BAC0464\|znuB/yebI\|sp\|P39832\|ZNUB_ECO | 93.487 | 261 | 17 | 0 | 1 | 261 | 1 | 261 | 2,13E-159 | 479 | 100 | BAC0464\|znuB/yebI\|sp\|P39832\|ZNUB_ECOL |
| 16346_chromosome | znuC/yebM | *Phytobacter diazotrophicus* | Pd-PT2 | AIPHEM_00897 | BAC0465\|znuC/yebM\|sp\|P0A9X1\|ZNUC_EC | 88.4 | 250 | 29 | 0 | 1 | 250 | 1 | 250 | 5,21E-150 | 452 | 99 | BAC0465\|znuC/yebM\|sp\|P0A9X1\|ZNUC_ECO |
| 16346_chromosome | zraR/hydH | *Phytobacter diazotrophicus* | Pd-PT2 | AIPHEM_03293 | BAC0467\|zraR/hydH\|sp\|P14375\|ZRAR_ECO | 87.5 | 8 | 1 | 0 | 6 | 13 | 320 | 327 | 6 | 18.1 | 93 | BAC0467\|zraR/hydH\|sp\|P14375\|ZRAR_ECOL |
| 16346_chromosome | zraR/hydH | *Phytobacter diazotrophicus* | Pd-PT2 | AIPHEM_03343 | BAC0467\|zraR/hydH\|sp\|P14375\|ZRAR_ECO | 83.521 | 443 | 71 | 1 | 1 | 443 | 1 | 441 | 0 | 746 | 100 | BAC0467\|zraR/hydH\|sp\|P14375\|ZRAR_ECOL |
| 16346_chromosome | zupT/ygiE | *Phytobacter diazotrophicus* | Pd-PT2 | AIPHEM_02511 | BAC0469\|zupT/ygiE\|sp\|P0A8H3\|ZUPT_ECO | 88.803 | 259 | 27 | 1 | 1 | 259 | 1 | 257 | 9,00E-142 | 431 | 100 | BAC0469\|zupT/ygiE\|sp\|P0A8H3\|ZUPT_ECOL |
| 16346_chromosome | zur/yjbK | *Phytobacter diazotrophicus* | Pd-PT2 | AIPHEM_05302 | BAC0470\|zur/yjbK\|sp\|P0AC51\|ZUR_ECOLI | 88.304 | 171 | 20 | 0 | 1 | 171 | 1 | 171 | 2.17e-114 | 317 | 100 | BAC0470\|zur/yjbK\|sp\|P0AC51\|ZUR_ECOLI |
| 16510_chromosome | acrA | *Phytobacter diazotrophicus* | Pd-PT1 | BGBGBO_04379 | BAC0005\|acrA\|sp\|P0AE06\|ACRA_ECOLI | 84.171 | 398 | 62 | 1 | 1 | 398 | 1 | 397 | 0 | 642 | 100 | BAC0005\|acrA\|sp\|P0AE06\|ACRA_ECOLI |
| 16510_chromosome | acrB | *Phytobacter diazotrophicus* | Pd-PT1 | BGBGBO_04380 | BAC0006\|acrB\|sp\|P31224\|ACRB_ECOLI | 89.228 | 1049 | 113 | 0 | 1 | 1049 | 1 | 1049 | 0 | 1907 | 100 | BAC0006\|acrB\|sp\|P31224\|ACRB_ECOLI |
| 16510_chromosome | acrD | *Phytobacter diazotrophicus* | Pd-PT1 | BGBGBO_01454 | BAC0563\|acrD\|tr\|Q8ZN77\|Q8ZN77_SALTY | 90.725 | 1035 | 96 | 0 | 1 | 1035 | 1 | 1035 | 0 | 1945 | 99 | BAC0563\|acrD\|tr\|Q8ZN77\|Q8ZN77_SALTY |
| 16510_chromosome | actP/yjcG | *Phytobacter diazotrophicus* | Pd-PT1 | BGBGBO_05237 | BAC0564\|actP/yjcG\|sp\|P32705\|ACTP_ECOL | 90.71 | 549 | 51 | 0 | 1 | 549 | 1 | 549 | 0 | 1009 | 100 | BAC0564\|actP/yjcG\|sp\|P32705\|ACTP_ECOLI |
| 16510_chromosome | arsB | *Phytobacter diazotrophicus* | Pd-PT1 | BGBGBO_03042 | BAC0577\|arsB\|sp\|P74985\|ARSB_YEREN | 90.443 | 429 | 41 | 0 | 1 | 429 | 1 | 429 | 0 | 769 | 100 | BAC0577\|arsB\|sp\|P74985\|ARSB_YEREN |
| 16510_chromosome | arsC | *Phytobacter diazotrophicus* | Pd-PT1 | BGBGBO_02512 | BAC0584\|arsC\|sp\|O50595\|ARSC_ACIMA | 92.199 | 141 | 11 | 0 | 1 | 141 | 1 | 141 | 3,26E-80 | 269 | 100 | BAC0584\|arsC\|sp\|O50595\|ARSC_ACIMA |
| 16510_chromosome | arsC | *Phytobacter diazotrophicus* | Pd-PT1 | BGBGBO_03043 | BAC0584\|arsC\|sp\|O50595\|ARSC_ACIMA | 83.688 | 141 | 23 | 0 | 1 | 141 | 1 | 141 | 3,01E-75 | 256 | 100 | BAC0584\|arsC\|sp\|O50595\|ARSC_ACIMA |
| 16510_chromosome | arsH | *Phytobacter diazotrophicus* | Pd-PT1 | BGBGBO_03040 | BAC0034\|arsH\|tr\|E8PS81\|E8PS81_YERPE | 92.241 | 232 | 18 | 0 | 1 | 232 | 1 | 232 | 7,10E-150 | 450 | 100 | BAC0034\|arsH\|tr\|E8PS81\|E8PS81_YERPE |
| 16510_chromosome | arsR | *Phytobacter diazotrophicus* | Pd-PT1 | BGBGBO_03041 | BAC0588\|arsR\|tr\|P74986\|P74986_YEREN | 82.178 | 101 | 17 | 1 | 1 | 100 | 1 | 101 | 9.43e-59 | 172 | 94 | BAC0588\|arsR\|tr\|P74986\|P74986_YEREN |
| 16510_chromosome | baeR | *Phytobacter diazotrophicus* | Pd-PT1 | BGBGBO_01791 | BAC0039\|baeR\|sp\|P69228\|BAER_ECOLI | 93.75 | 240 | 15 | 0 | 1 | 240 | 1 | 240 | 7,63E-154 | 461 | 100 | BAC0039\|baeR\|sp\|P69228\|BAER_ECOLI |
| 16510_chromosome | bcr | *Phytobacter diazotrophicus* | Pd-PT1 | BGBGBO_01684 | BAC0041\|bcr\|sp\|P28246\|BCR_ECOLI | 85.859 | 396 | 56 | 0 | 1 | 396 | 1 | 396 | 0 | 662 | 99 | BAC0041\|bcr\|sp\|P28246\|BCR_ECOLI |
| 16510_chromosome | bhsA/ycfR/com | *Phytobacter diazotrophicus* | Pd-PT1 | BGBGBO_02167 | BAC0049\|bhsA/ycfR/comC\|sp\|P0AB40\|BHSA | 81.176 | 85 | 16 | 0 | 1 | 85 | 1 | 85 | 2,21E-31 | 141 | 100 | BAC0049\|bhsA/ycfR/comC\|sp\|P0AB40\|BHSA_ |

| | | | | | | | | | | | | | | | | | |
|---|---|---|---|---|---|---|---|---|---|---|---|---|---|---|---|---|---|
| 16510_chromosome | copA | *Phytobacter diazotrophicus* | Pd-PT1 | BGBGBO_04357 | BAC0725\|copA\|sp\|Q59385\|COPA_ECOLI | 85.252 | 834 | 122 | 1 | 1 | 833 | 1 | 834 | 0 | 1394 | 100 | BAC0725\|copA\|sp\|Q59385\|COPA_ECOLI |
| 16510_chromosome | corA | *Phytobacter diazotrophicus* | Pd-PT1 | BGBGBO_05410 | BAC0641\|corA\|sp\|P0A2R8\|CORA_SALTY | 95.253 | 316 | 15 | 0 | 1 | 316 | 1 | 316 | 0 | 616 | 100 | BAC0641\|corA\|sp\|P0A2R8\|CORA_SALTY |
| 16510_chromosome | corC | *Phytobacter diazotrophicus* | Pd-PT1 | BGBGBO_03994 | BAC0088\|corC\|sp\|P0A2L3\|CORC_SALTY | 93.836 | 292 | 17 | 1 | 1 | 291 | 1 | 292 | 0 | 529 | 100 | BAC0088\|corC\|sp\|P0A2L3\|CORC_SALTY |
| 16510_chromosome | corD | *Phytobacter diazotrophicus* | Pd-PT1 | BGBGBO_04804 | BAC0644\|corD\|sp\|Q56017\|APAG_SALTY | 84.8 | 125 | 19 | 0 | 1 | 125 | 1 | 125 | 2.34e-77 | 220 | 100 | BAC0644\|corD\|sp\|Q56017\|APAG_SALTY |
| 16510_chromosome | cpxA | *Phytobacter diazotrophicus* | Pd-PT1 | BGBGBO_05532 | BAC0532\|cpxA\|tr\|C4WZK5\|C4WZK5_KLEPN | 94.53 | 457 | 25 | 0 | 1 | 457 | 1 | 457 | 0 | 822 | 100 | BAC0532\|cpxA\|tr\|C4WZK5\|C4WZK5_KLEPN |
| 16510_chromosome | cpxR | *Phytobacter diazotrophicus* | Pd-PT1 | BGBGBO_05531 | BAC0533\|cpxR\|tr\|C4WZK6\|C4WZK6_KLEPN | 96.121 | 232 | 9 | 0 | 1 | 232 | 1 | 232 | 4.62e-155 | 425 | 100 | BAC0533\|cpxR\|tr\|C4WZK6\|C4WZK6_KLEPN |
| 16510_chromosome | cueR/ybbI | *Phytobacter diazotrophicus* | Pd-PT1 | BGBGBO_04315 | BAC0105\|cueR/ybbI\|sp\|P0A9G4\|CUER_ECO | 84.328 | 134 | 21 | 0 | 1 | 134 | 1 | 134 | 2.71e-86 | 243 | 97 | BAC0105\|cueR/ybbI\|sp\|P0A9G4\|CUER_ECOL |
| 16510_chromosome | cutA | *Phytobacter diazotrophicus* | Pd-PT1 | BGBGBO_05149 | BAC0113\|cutA\|sp\|P69488\|CUTA_ECOLI | 80.392 | 102 | 20 | 0 | 6 | 107 | 11 | 112 | 8.94e-61 | 177 | 95 | BAC0113\|cutA\|sp\|P69488\|CUTA_ECOLI |
| 16510_chromosome | cutE/lnt | *Phytobacter diazotrophicus* | Pd-PT1 | BGBGBO_03995 | BAC0115\|cutE/lnt\|sp\|P23930\|LNT_ECOLI | 83.398 | 512 | 85 | 0 | 1 | 512 | 1 | 512 | 0 | 882 | 100 | BAC0115\|cutE/lnt\|sp\|P23930\|LNT_ECOLI |
| 16510_chromosome | dsbA | *Phytobacter diazotrophicus* | Pd-PT1 | BGBGBO_05592 | BAC0136\|dsbA\|sp\|P0AEG4\|DSBA_ECOLI | 80.769 | 208 | 39 | 1 | 1 | 207 | 1 | 208 | 3,51E-114 | 360 | 100 | BAC0136\|dsbA\|sp\|P0AEG4\|DSBA_ECOLI |
| 16510_chromosome | dsbB | *Phytobacter diazotrophicus* | Pd-PT1 | BGBGBO_03326 | BAC0137\|dsbB\|sp\|P0A6M2\|DSBB_ECOLI | 82.955 | 176 | 30 | 0 | 1 | 176 | 1 | 176 | 1.18e-112 | 313 | 100 | BAC0137\|dsbB\|sp\|P0A6M2\|DSBB_ECOLI |
| 16510_chromosome | dsbC | *Phytobacter diazotrophicus* | Pd-PT1 | BGBGBO_00952 | BAC0138\|dsbC\|sp\|P0AEG6\|DSBC_ECOLI | 82.278 | 237 | 41 | 1 | 1 | 237 | 1 | 236 | 5,42E-135 | 412 | 100 | BAC0138\|dsbC\|sp\|P0AEG6\|DSBC_ECOLI |
| 16510_chromosome | emmdR | *Phytobacter diazotrophicus* | Pd-PT1 | BGBGBO_01918 | BAC0146\|emmdR\|tr\|D5CJ69\|D5CJ69_ENTC | 89.542 | 459 | 48 | 0 | 1 | 459 | 1 | 459 | 0 | 825 | 99 | BAC0146\|emmdR\|tr\|D5CJ69\|D5CJ69_ENTCO |
| 16510_chromosome | emrA | *Phytobacter diazotrophicus* | Pd-PT1 | BGBGBO_01220 | BAC0147\|emrA\|sp\|P27303\|EMRA_ECOLI | 83.077 | 390 | 66 | 0 | 1 | 390 | 1 | 390 | 0 | 659 | 100 | BAC0147\|emrA\|sp\|P27303\|EMRA_ECOLI |
| 16510_chromosome | emrB | *Phytobacter diazotrophicus* | Pd-PT1 | BGBGBO_01219 | BAC0148\|emrB\|sp\|P0AEJ0\|EMRB_ECOLI | 94.024 | 502 | 30 | 0 | 1 | 502 | 1 | 502 | 0 | 939 | 98 | BAC0148\|emrB\|sp\|P0AEJ0\|EMRB_ECOLI |
| 16510_chromosome | emrD | *Phytobacter diazotrophicus* | Pd-PT1 | BGBGBO_00027 | BAC0149\|emrD\|sp\|P31442\|EMRD_ECOLI | 82.308 | 390 | 69 | 0 | 1 | 390 | 1 | 390 | 0 | 566 | 94 | BAC0149\|emrD\|sp\|P31442\|EMRD_ECOLI |
| 16510_chromosome | emrR | *Phytobacter diazotrophicus* | Pd-PT1 | BGBGBO_01221 | BAC0559\|emrR\|sp\|P0ACR9\|MPRA_ECOLI | 91.429 | 175 | 15 | 0 | 1 | 175 | 1 | 175 | 1,52E-105 | 335 | 99 | BAC0559\|emrR\|sp\|P0ACR9\|MPRA_ECOLI |
| 16510_chromosome | fabI | *Phytobacter diazotrophicus* | Pd-PT1 | BGBGBO_02613 | BAC0156\|fabI\|sp\|P0AEK4\|FABI_ECOLI | 93.893 | 262 | 16 | 0 | 1 | 262 | 1 | 262 | 0 | 510 | 100 | BAC0156\|fabI\|sp\|P0AEK4\|FABI_ECOLI |
| 16510_chromosome | fieF/yiip | *Phytobacter diazotrophicus* | Pd-PT1 | BGBGBO_05529 | BAC0167\|fieF/yiip\|sp\|P69380\|FIEF_ECOLI | 88.356 | 292 | 34 | 0 | 1 | 292 | 1 | 292 | 0 | 516 | 99 | BAC0167\|fieF/yiip\|sp\|P69380\|FIEF_ECOLI |
| 16510_chromosome | glpF | *Phytobacter diazotrophicus* | Pd-PT1 | BGBGBO_05516 | BAC0181\|glpF\|sp\|P0AER0\|GLPF_ECOLI | 89.362 | 282 | 29 | 1 | 1 | 282 | 1 | 281 | 0 | 515 | 100 | BAC0181\|glpF\|sp\|P0AER0\|GLPF_ECOLI |
| 16510_chromosome | ibpA | *Phytobacter diazotrophicus* | Pd-PT1 | BGBGBO_00017 | BAC0194\|ibpA\|sp\|P0C054\|IBPA_ECOLI | 94.161 | 137 | 8 | 0 | 1 | 137 | 1 | 137 | 9,34E-80 | 265 | 100 | BAC0194\|ibpA\|sp\|P0C054\|IBPA_ECOLI |
| 16510_chromosome | ibpB | *Phytobacter diazotrophicus* | Pd-PT1 | BGBGBO_00018 | BAC0195\|ibpB\|sp\|P0C058\|IBPB_ECOLI | 80.986 | 142 | 27 | 0 | 1 | 142 | 1 | 142 | 2,54E-70 | 244 | 100 | BAC0195\|ibpB\|sp\|P0C058\|IBPB_ECOLI |
| 16510_chromosome | iclR | *Phytobacter diazotrophicus* | Pd-PT1 | BGBGBO_05309 | BAC0196\|iclR\|sp\|P16528\|ICLR_ECOLI | 87.591 | 274 | 34 | 0 | 1 | 274 | 1 | 274 | 0 | 497 | 99 | BAC0196\|iclR\|sp\|P16528\|ICLR_ECOLI |
| 16510_chromosome | kexD | *Phytobacter diazotrophicus* | Pd-PT1 | BGBGBO_02433 | BAC0492\|kexD\|tr\|A6TA71\|A6TA71_KLEP7 | 85.921 | 1037 | 146 | 0 | 1 | 1037 | 1 | 1037 | 0 | 1835 | 99 | BAC0492\|kexD\|tr\|A6TA71\|A6TA71_KLEP7 |
| 16510_chromosome | kpnE | *Phytobacter diazotrophicus* | Pd-PT1 | BGBGBO_02532 | BAC0476\|kpnE\|tr\|C4X7Z3\|C4X7Z3_KLEPN | 81.667 | 120 | 22 | 0 | 1 | 120 | 1 | 120 | 1.63e-65 | 189 | 100 | BAC0476\|kpnE\|tr\|C4X7Z3\|C4X7Z3_KLEPN |
| 16510_chromosome | kpnF | *Phytobacter diazotrophicus* | Pd-PT1 | BGBGBO_02533 | BAC0477\|kpnF\|tr\|C4X7Z4\|C4X7Z4_KLEPN | 83.486 | 109 | 18 | 0 | 1 | 109 | 1 | 109 | 6.4e-63 | 182 | 100 | BAC0477\|kpnF\|tr\|C4X7Z4\|C4X7Z4_KLEPN |
| 16510_chromosome | kpnO | *Phytobacter diazotrophicus* | Pd-PT1 | BGBGBO_01665 | BAC0529\|kpnO\|tr\|C4XBC3\|C4XBC3_KLEPN | 82.133 | 375 | 55 | 3 | 1 | 373 | 1 | 365 | 0 | 605 | 100 | BAC0529\|kpnO\|tr\|C4XBC3\|C4XBC3_KLEPN |
| 16510_chromosome | marA | *Phytobacter diazotrophicus* | Pd-PT1 | BGBGBO_02929 | BAC0560\|marA\|sp\|P0ACH5\|MARA_ECOLI | 92.126 | 127 | 10 | 0 | 1 | 127 | 1 | 127 | 2,63E-71 | 245 | 100 | BAC0560\|marA\|sp\|P0ACH5\|MARA_ECOLI |
| 16510_chromosome | marR | *Phytobacter diazotrophicus* | Pd-PT1 | BGBGBO_02928 | BAC0561\|marR\|sp\|P27245\|MARR_ECOLI | 86.806 | 144 | 19 | 0 | 11 | 154 | 1 | 144 | 8.17e-94 | 263 | 94 | BAC0561\|marR\|sp\|P27245\|MARR_ECOLI |
| 16510_chromosome | mdfA/cmr | *Phytobacter diazotrophicus* | Pd-PT1 | BGBGBO_03793 | BAC0208\|mdfA/cmr\|sp\|P0AEY8\|MDFA_ECO | 87.286 | 409 | 52 | 0 | 1 | 409 | 1 | 409 | 0 | 716 | 99 | BAC0208\|mdfA/cmr\|sp\|P0AEY8\|MDFA_ECOL |
| 16510_chromosome | mdtB/yegN | *Phytobacter diazotrophicus* | Pd-PT1 | BGBGBO_01795 | BAC0211\|mdtB/yegN\|sp\|P76398\|MDTB_ECO | 90.192 | 1040 | 102 | 0 | 1 | 1040 | 1 | 1040 | 0 | 1837 | 100 | BAC0211\|mdtB/yegN\|sp\|P76398\|MDTB_ECOL |
| 16510_chromosome | mdtC/yegO | *Phytobacter diazotrophicus* | Pd-PT1 | BGBGBO_01794 | BAC0212\|mdtC/yegO\|sp\|P76399\|MDTC_ECO | 89.561 | 1025 | 107 | 0 | 1 | 1025 | 1 | 1025 | 0 | 1819 | 100 | BAC0212\|mdtC/yegO\|sp\|P76399\|MDTC_ECO |
| 16510_chromosome | mdtG/yceE | *Phytobacter diazotrophicus* | Pd-PT1 | BGBGBO_02104 | BAC0215\|mdtG/yceE\|sp\|P25744\|MDTG_ECO | 83.168 | 404 | 68 | 0 | 2 | 405 | 5 | 408 | 0 | 660 | 99 | BAC0215\|mdtG/yceE\|sp\|P25744\|MDTG_ECO |
| 16510_chromosome | mdtK/ydhE | *Phytobacter diazotrophicus* | Pd-PT1 | BGBGBO_02331 | BAC0218\|mdtK/ydhE\|sp\|P37340\|MDTK_ECO | 89.278 | 457 | 49 | 0 | 1 | 457 | 1 | 457 | 0 | 814 | 100 | BAC0218\|mdtK/ydhE\|sp\|P37340\|MDTK_ECOL |
| 16510_chromosome | mgtA | *Phytobacter diazotrophicus* | Pd-PT1 | BGBGBO_05021 | BAC0087\|mgtA\|sp\|P0ABB8\|ATMA_ECOLI | 85.128 | 901 | 131 | 1 | 1 | 901 | 1 | 898 | 0 | 1600 | 100 | BAC0087\|mgtA\|sp\|P0ABB8\|ATMA_ECOLI |
| 16510_chromosome | mntH/yfeP | *Phytobacter diazotrophicus* | Pd-PT1 | BGBGBO_01495 | BAC0251\|mntH/yfeP\|sp\|P0A769\|MNTH_ECO | 90.291 | 412 | 40 | 0 | 1 | 412 | 1 | 412 | 0 | 731 | 100 | BAC0251\|mntH/yfeP\|sp\|P0A769\|MNTH_ECOL |
| 16510_chromosome | mntP/yebN | *Phytobacter diazotrophicus* | Pd-PT1 | BGBGBO_03354 | BAC0252\|mntP/yebN\|sp\|P76264\|MNTP_ECO | 82.796 | 186 | 32 | 0 | 1 | 186 | 1 | 186 | 2.72e-113 | 316 | 99 | BAC0252\|mntP/yebN\|sp\|P76264\|MNTP_ECO |
| 16510_chromosome | mntR | *Phytobacter diazotrophicus* | Pd-PT1 | BGBGBO_03853 | BAC0253\|mntR\|sp\|P0A9F1\|MNTR_ECOLI | 89.542 | 153 | 15 | 1 | 1 | 152 | 1 | 153 | 6,73E-81 | 269 | 97 | BAC0253\|mntR\|sp\|P0A9F1\|MNTR_ECOLI |
| 16510_chromosome | modA | *Phytobacter diazotrophicus* | Pd-PT1 | BGBGBO_03911 | BAC0609\|modA\|sp\|P37329\|MODA_ECOLI | 83.529 | 255 | 42 | 0 | 1 | 255 | 1 | 255 | 6.3e-160 | 439 | 99 | BAC0609\|modA\|sp\|P37329\|MODA_ECOLI |
| 16510_chromosome | modB | *Phytobacter diazotrophicus* | Pd-PT1 | BGBGBO_03910 | BAC0610\|modB\|sp\|P0AF01\|MODB_ECOLI | 91.703 | 229 | 19 | 0 | 1 | 229 | 1 | 229 | 1.23e-140 | 388 | 100 | BAC0610\|modB\|sp\|P0AF01\|MODB_ECOLI |
| 16510_chromosome | modC | *Phytobacter diazotrophicus* | Pd-PT1 | BGBGBO_03909 | BAC0611\|modC\|sp\|P09833\|MODC_ECOLI | 85.795 | 352 | 50 | 0 | 1 | 352 | 1 | 352 | 0 | 583 | 100 | BAC0611\|modC\|sp\|P09833\|MODC_ECOLI |
| 16510_chromosome | modE | *Phytobacter diazotrophicus* | Pd-PT1 | BGBGBO_03914 | BAC0608\|modE\|sp\|P0A9G8\|MODE_ECOLI | 82.061 | 262 | 47 | 0 | 1 | 262 | 1 | 262 | 1.69e-141 | 393 | 100 | BAC0608\|modE\|sp\|P0A9G8\|MODE_ECOLI |
| 16510_chromosome | nfsA | *Phytobacter diazotrophicus* | Pd-PT1 | BGBGBO_03777 | BAC0540\|nfsA\|sp\|P17117\|NFSA_ECOLI | 81.667 | 240 | 44 | 0 | 1 | 240 | 1 | 240 | 3,13E-128 | 398 | 100 | BAC0540\|nfsA\|sp\|P17117\|NFSA_ECOLI |
| 16510_chromosome | nikA | *Phytobacter diazotrophicus* | Pd-PT1 | BGBGBO_00321 | BAC0270\|nikA\|sp\|P33590\|NIKA_ECOLI | 80.88 | 523 | 100 | 0 | 1 | 523 | 2 | 524 | 0 | 899 | 100 | BAC0270\|nikA\|sp\|P33590\|NIKA_ECOLI |
| 16510_chromosome | nikB | *Phytobacter diazotrophicus* | Pd-PT1 | BGBGBO_00320 | BAC0271\|nikB\|sp\|P33591\|NIKB_ECOLI | 84.076 | 314 | 50 | 0 | 1 | 314 | 1 | 314 | 0 | 548 | 100 | BAC0271\|nikB\|sp\|P33591\|NIKB_ECOLI |
| 16510_chromosome | nikC | *Phytobacter diazotrophicus* | Pd-PT1 | BGBGBO_00319 | BAC0272\|nikC\|sp\|P0AFA9\|NIKC_ECOLI | 84.477 | 277 | 43 | 0 | 1 | 277 | 1 | 277 | 5.59e-163 | 449 | 100 | BAC0272\|nikC\|sp\|P0AFA9\|NIKC_ECOLI |
| 16510_chromosome | nikR | *Phytobacter diazotrophicus* | Pd-PT1 | BGBGBO_00316 | BAC0275\|nikR\|sp\|P0A6Z6\|NIKR_ECOLI | 81.818 | 132 | 24 | 0 | 1 | 132 | 1 | 132 | 2.55e-68 | 198 | 89 | BAC0275\|nikR\|sp\|P0A6Z6\|NIKR_ECOLI |
| 16510_chromosome | oqxA | *Phytobacter diazotrophicus* | Pd-PT1 | BGBGBO_03217 | BAC0294\|oqxA\|tr\|Q69HW3\|Q69HW3_ECOLX | 90.537 | 391 | 37 | 0 | 1 | 391 | 1 | 391 | 0 | 684 | 100 | BAC0294\|oqxA\|tr\|Q69HW3\|Q69HW3_ECOLX |
| 16510_chromosome | oqxB | *Phytobacter diazotrophicus* | Pd-PT1 | BGBGBO_03218 | BAC0295\|oqxB\|tr\|Q69HW2\|Q69HW2_ECOLX | 96.952 | 1050 | 32 | 0 | 1 | 1050 | 1 | 1050 | 0 | 2056 | 100 | BAC0295\|oqxB\|tr\|Q69HW2\|Q69HW2_ECOLX |
| 16510_chromosome | ostA/lptD | *Phytobacter diazotrophicus* | Pd-PT1 | BGBGBO_04800 | BAC0296\|ostA/lptD\|sp\|P31554\|LPTD_ECOLI | 82.398 | 784 | 134 | 3 | 9 | 788 | 1 | 784 | 0 | 1366 | 99 | BAC0296\|ostA/lptD\|sp\|P31554\|LPTD_ECOLI |
| 16510_chromosome | oxyRkp | *Phytobacter diazotrophicus* | Pd-PT1 | BGBGBO_05478 | BAC0536\|oxyRkp\|tr\|C4WZN6\|C4WZN6_KLE | 97.705 | 305 | 7 | 0 | 1 | 305 | 1 | 305 | 0 | 611 | 100 | BAC0536\|oxyRkp\|tr\|C4WZN6\|C4WZN6_KLEP |
| 16510_chromosome | pcoA | *Phytobacter diazotrophicus* | Pd-PT1 | BGBGBO_02039 | BAC0303\|pcoA\|sp\|Q47452\|PCOA_ECOLX | 100 | 605 | 0 | 0 | 1 | 605 | 1 | 605 | 0 | 1255 | 100 | BAC0303\|pcoA\|sp\|Q47452\|PCOA_ECOLX |
| 16510_chromosome | pcoB | *Phytobacter diazotrophicus* | Pd-PT1 | BGBGBO_02040 | BAC0304\|pcoB\|sp\|Q47453\|PCOB_ECOLX | 100 | 296 | 0 | 0 | 3 | 298 | 1 | 296 | 0 | 609 | 99 | BAC0304\|pcoB\|sp\|Q47453\|PCOB_ECOLX |
| 16510_chromosome | pcoC | *Phytobacter diazotrophicus* | Pd-PT1 | BGBGBO_02041 | BAC0305\|pcoC\|sp\|Q47454\|PCOC_ECOLX | 100 | 126 | 0 | 0 | 1 | 126 | 1 | 126 | 1,04E-75 | 256 | 100 | BAC0305\|pcoC\|sp\|Q47454\|PCOC_ECOLX |
| 16510_chromosome | pcoD | *Phytobacter diazotrophicus* | Pd-PT1 | BGBGBO_02042 | BAC0306\|pcoD\|sp\|Q47455\|PCOD_ECOLX | 99.676 | 309 | 1 | 0 | 1 | 309 | 1 | 309 | 0 | 611 | 100 | BAC0306\|pcoD\|sp\|Q47455\|PCOD_ECOLX |
| 16510_chromosome | pcoE | *Phytobacter diazotrophicus* | Pd-PT1 | BGBGBO_02045 | BAC0307\|pcoE\|sp\|Q47459\|PCOE_ECOLX | 90.972 | 144 | 13 | 0 | 1 | 144 | 1 | 144 | 1.94e-83 | 237 | 100 | BAC0307\|pcoE\|sp\|Q47459\|PCOE_ECOLX |
| 16510_chromosome | pcoR | *Phytobacter diazotrophicus* | Pd-PT1 | BGBGBO_02043 | BAC0308\|pcoR\|sp\|Q47456\|PCOR_ECOLX | 99.558 | 226 | 1 | 0 | 1 | 226 | 1 | 226 | 4.31e-167 | 455 | 100 | BAC0308\|pcoR\|sp\|Q47456\|PCOR_ECOLX |
| 16510_chromosome | pcoS | *Phytobacter diazotrophicus* | Pd-PT1 | BGBGBO_02044 | BAC0309\|pcoS\|sp\|Q47457\|PCOS_ECOLX | 98.712 | 466 | 6 | 0 | 1 | 466 | 1 | 466 | 0 | 945 | 100 | BAC0309\|pcoS\|sp\|Q47457\|PCOS_ECOLX |
| 16510_chromosome | phoB | *Phytobacter diazotrophicus* | Pd-PT1 | BGBGBO_02185 | BAC0530\|phoB\|tr\|C4X6T6\|C4X6T6_KLEPN | 90.991 | 222 | 20 | 0 | 1 | 222 | 15 | 236 | 3,26E-136 | 417 | 99 | BAC0530\|phoB\|tr\|C4X6T6\|C4X6T6_KLEPN |
| 16510_chromosome | phoR | *Phytobacter diazotrophicus* | Pd-PT1 | BGBGBO_02184 | BAC0531\|phoR\|tr\|C4X6T5\|C4X6T5_KLEPN | 81.59 | 478 | 87 | 1 | 1 | 477 | 5 | 482 | 0 | 827 | 99 | BAC0531\|phoR\|tr\|C4X6T5\|C4X6T5_KLEPN |
| 16510_chromosome | pitA | *Phytobacter diazotrophicus* | Pd-PT1 | BGBGBO_00269 | BAC0312\|pitA\|sp\|P0AFJ7\|PITA_ECOLI | 85.972 | 499 | 69 | 1 | 1 | 498 | 1 | 499 | 0 | 845 | 100 | BAC0312\|pitA\|sp\|P0AFJ7\|PITA_ECOLI |
| 16510_chromosome | pstA | *Phytobacter diazotrophicus* | Pd-PT1 | BGBGBO_05633 | BAC0315\|pstA\|sp\|P07654\|PSTA_ECOLI | 91.525 | 295 | 25 | 0 | 1 | 295 | 1 | 295 | 0 | 544 | 100 | BAC0315\|pstA\|sp\|P07654\|PSTA_ECOLI |
| 16510_chromosome | pstB | *Phytobacter diazotrophicus* | Pd-PT1 | BGBGBO_05634 | BAC0316\|pstB\|sp\|P0AAH0\|PSTB_ECOLI | 97.276 | 257 | 7 | 0 | 1 | 257 | 1 | 257 | 0 | 526 | 100 | BAC0316\|pstB\|sp\|P0AAH0\|PSTB_ECOLI |
| 16510_chromosome | pstC | *Phytobacter diazotrophicus* | Pd-PT1 | BGBGBO_05632 | BAC0317\|pstC\|sp\|P0AGH8\|PSTC_ECOLI | 94.984 | 319 | 16 | 0 | 1 | 319 | 1 | 319 | 0 | 594 | 100 | BAC0317\|pstC\|sp\|P0AGH8\|PSTC_ECOLI |
| 16510_chromosome | pstS | *Phytobacter diazotrophicus* | Pd-PT1 | BGBGBO_05631 | BAC0318\|pstS\|sp\|P0AG82\|PSTS_ECOLI | 87.861 | 346 | 42 | 0 | 1 | 346 | 1 | 346 | 0 | 602 | 100 | BAC0318\|pstS\|sp\|P0AG82\|PSTS_ECOLI |
| 16510_chromosome | rcnR/yohL | *Phytobacter diazotrophicus* | Pd-PT1 | BGBGBO_01344 | BAC0332\|rcnR/yohL\|sp\|P64530\|RCNR_ECO | 87.778 | 90 | 11 | 0 | 1 | 90 | 1 | 90 | 2,23E-39 | 161 | 100 | BAC0332\|rcnR/yohL\|sp\|P64530\|RCNR_ECOL |
| 16510_chromosome | robA | *Phytobacter diazotrophicus* | Pd-PT1 | BGBGBO_04877 | BAC0334\|robA\|sp\|P0ACI0\|ROB_ECOLI | 81.315 | 289 | 54 | 0 | 1 | 289 | 1 | 289 | 2,26E-164 | 494 | 100 | BAC0334\|robA\|sp\|P0ACI0\|ROB_ECOLI |
| 16510_chromosome | rpoS | *Phytobacter diazotrophicus* | Pd-PT1 | BGBGBO_01126 | BAC0335\|rpoS\|sp\|P35540\|RPOS_SHIFL | 98.788 | 330 | 4 | 0 | 1 | 330 | 1 | 330 | 0 | 652 | 100 | BAC0335\|rpoS\|sp\|P35540\|RPOS_SHIFL |
| 16510_chromosome | silA | *Phytobacter diazotrophicus* | Pd-PT1 | BGBGBO_02032 | BAC0341\|silA\|sp\|Q9ZHC9\|SILA_SALTM | 99.332 | 1048 | 7 | 0 | 1 | 1048 | 1 | 1048 | 0 | 2106 | 100 | BAC0341\|silA\|sp\|Q9ZHC9\|SILA_SALTM |
| 16510_chromosome | silB | *Phytobacter diazotrophicus* | Pd-PT1 | BGBGBO_02031 | BAC0342\|silB\|sp\|Q9ZHD0\|SILB_SALTM | 96.279 | 430 | 16 | 0 | 1 | 430 | 1 | 430 | 0 | 858 | 100 | BAC0342\|silB\|sp\|Q9ZHD0\|SILB_SALTM |
| 16510_chromosome | silC | *Phytobacter diazotrophicus* | Pd-PT1 | BGBGBO_02029 | BAC0343\|silC\|sp\|Q9ZHD2\|SILC_SALTM | 96.746 | 461 | 15 | 0 | 1 | 461 | 1 | 461 | 0 | 908 | 100 | BAC0343\|silC\|sp\|Q9ZHD2\|SILC_SALTM |
| 16510_chromosome | silE | *Phytobacter diazotrophicus* | Pd-PT1 | BGBGBO_02026 | BAC0344\|silE\|sp\|Q9Z4N3\|SILE_SALTM | 80.42 | 143 | 28 | 0 | 1 | 143 | 1 | 143 | 1.19e-84 | 239 | 100 | BAC0344\|silE\|sp\|Q9Z4N3\|SILE_SALTM |
| 16510_chromosome | silF | *Phytobacter diazotrophicus* | Pd-PT1 | BGBGBO_02030 | tr\|R4WBT7\|R4WBT7_KLEPN | 97.436 | 117 | 3 | 0 | 1 | 117 | 1 | 117 | 1.37e-82 | 232 | 100 | tr\|R4WBT7\|R4WBT7_KLEPN |
| 16510_chromosome | silP | *Phytobacter diazotrophicus* | Pd-PT1 | BGBGBO_02034 | BAC0346\|silP\|sp\|Q9ZHC7\|SILP_SALTM | 98.157 | 814 | 14 | 1 | 1 | 813 | 11 | 824 | 0 | 1625 | 100 | BAC0346\|silP\|sp\|Q9ZHC7\|SILP_SALTM |
| 16510_chromosome | silR | *Phytobacter diazotrophicus* | Pd-PT1 | BGBGBO_02028 | BAC0347\|silR\|sp\|Q9ZHD3\|SILR_SALTM | 92.982 | 228 | 14 | 2 | 1 | 226 | 1 | 228 | 1,07E-136 | 419 | 100 | BAC0347\|silR\|sp\|Q9ZHD3\|SILR_SALTM |
| 16510_chromosome | silS | *Phytobacter diazotrophicus* | Pd-PT1 | BGBGBO_02027 | BAC0348\|silS\|sp\|Q9ZHD4\|SILS_SALTM | 92.713 | 494 | 32 | 3 | 1 | 490 | 1 | 494 | 0 | 922 | 99 | BAC0348\|silS\|sp\|Q9ZHD4\|SILS_SALTM |
| 16510_chromosome | smdA | *Phytobacter diazotrophicus* | Pd-PT1 | BGBGBO_04411 | BAC0353\|smdA\|tr\|A7VN01\|A7VN01_SERMA | 81.261 | 587 | 110 | 0 | 1 | 587 | 1 | 587 | 0 | 951 | 100 | BAC0353\|smdA\|tr\|A7VN01\|A7VN01_SERMA |
| 16510_chromosome | sodA | *Phytobacter diazotrophicus* | Pd-PT1 | BGBGBO_05536 | BAC0368\|sodA\|sp\|P00448\|SODM_ECOLI | 97.087 | 206 | 6 | 0 | 1 | 206 | 1 | 206 | 1,32E-136 | 417 | 100 | BAC0368\|sodA\|sp\|P00448\|SODM_ECOLI |
| 16510_chromosome | sodB | *Phytobacter diazotrophicus* | Pd-PT1 | BGBGBO_02342 | BAC0707\|sodB\|sp\|P0AGD3\|SODF_ECOLI | 90.674 | 193 | 18 | 0 | 1 | 193 | 1 | 193 | 2,05E-117 | 367 | 100 | BAC0707\|sodB\|sp\|P0AGD3\|SODF_ECOLI |
| 16510_chromosome | soxR | *Phytobacter diazotrophicus* | Pd-PT1 | BGBGBO_05247 | BAC0370\|soxR\|sp\|P0ACS2\|SOXR_ECOLI | 88.816 | 152 | 17 | 0 | 1 | 152 | 1 | 152 | 7,89E-86 | 281 | 100 | BAC0370\|soxR\|sp\|P0ACS2\|SOXR_ECOLI |
| 16510_chromosome | soxS | *Phytobacter diazotrophicus* | Pd-PT1 | BGBGBO_05248 | BAC0371\|soxS\|sp\|P0A9E2\|SOXS_ECOLI | 90.476 | 105 | 10 | 0 | 1 | 105 | 1 | 105 | 3.8e-69 | 197 | 98 | BAC0371\|soxS\|sp\|P0A9E2\|SOXS_ECOLI |
| 16510_chromosome | sugE | *Phytobacter diazotrophicus* | Pd-PT1 | BGBGBO_05134 | BAC0378\|sugE\|sp\|P69937\|SUGE_ECOLI | 87.5 | 104 | 13 | 0 | 1 | 104 | 1 | 104 | 3.32e-59 | 172 | 99 | BAC0378\|sugE\|sp\|P69937\|SUGE_ECOLI |
| 16510_chromosome | tolC | *Phytobacter diazotrophicus* | Pd-PT1 | BGBGBO_00781 | BAC0393\|tolC\|sp\|P02930\|TOLC_ECOLI | 86.57 | 484 | 61 | 2 | 1 | 480 | 1 | 484 | 0 | 825 | 99 | BAC0393\|tolC\|sp\|P02930\|TOLC_ECOLI |
| 16510_chromosome | ychH | *Phytobacter diazotrophicus* | Pd-PT1 | BGBGBO_03036 | BAC0434\|ychH\|sp\|P0AB49\|YCHH_ECOLI | 88.043 | 92 | 10 | 1 | 1 | 91 | 1 | 92 | 9,57E-32 | 140 | 100 | BAC0434\|ychH\|sp\|P0AB49\|YCHH_ECOLI |
| 16510_chromosome | yieF | *Phytobacter diazotrophicus* | Pd-PT1 | BGBGBO_05641 | BAC0541\|yieF\|sp\|P0AGE6\|YIEF_ECOLI | 86.631 | 187 | 25 | 0 | 1 | 187 | 1 | 187 | 2.32e-122 | 338 | 99 | BAC0541\|yieF\|sp\|P0AGE6\|YIEF_ECOLI |
| 16510_chromosome | zntR/yhdM | *Phytobacter diazotrophicus* | Pd-PT1 | BGBGBO_00492 | BAC0462\|zntR/yhdM\|sp\|P0ACS5\|ZNTR_ECO | 86.861 | 137 | 18 | 0 | 1 | 137 | 1 | 137 | 9.85e-90 | 252 | 99 | BAC0462\|zntR/yhdM\|sp\|P0ACS5\|ZNTR_ECO |
| 16510_chromosome | znuB/yebI | *Phytobacter diazotrophicus* | Pd-PT1 | BGBGBO_03399 | BAC0464\|znuB/yebI\|sp\|P39832\|ZNUB_ECOL | 93.103 | 261 | 18 | 0 | 1 | 261 | 1 | 261 | 2,35E-158 | 476 | 100 | BAC0464\|znuB/yebI\|sp\|P39832\|ZNUB_ECOLI |
| 16510_chromosome | znuC/yebM | *Phytobacter diazotrophicus* | Pd-PT1 | BGBGBO_03398 | BAC0465\|znuC/yebM\|sp\|P0A9X1\|ZNUC_EC | 88 | 250 | 30 | 0 | 1 | 250 | 1 | 250 | 2,53E-148 | 450 | 99 | BAC0465\|znuC/yebM\|sp\|P0A9X1\|ZNUC_ECO |
| 16510_chromosome | zraR/hydH | *Phytobacter diazotrophicus* | Pd-PT1 | BGBGBO_05326 | BAC0467\|zraR/hydH\|sp\|P14375\|ZRAR_ECO | 83.296 | 443 | 72 | 1 | 1 | 443 | 1 | 441 | 0 | 745 | 100 | BAC0467\|zraR/hydH\|sp\|P14375\|ZRAR_ECOL |
| 16510_chromosome | zupT/ygiE | *Phytobacter diazotrophicus* | Pd-PT1 | BGBGBO_00777 | BAC0469\|zupT/ygiE\|sp\|P0A8H3\|ZUPT_ECO | 88.803 | 259 | 27 | 1 | 1 | 259 | 1 | 257 | 9,00E-142 | 431 | 100 | BAC0469\|zupT/ygiE\|sp\|P0A8H3\|ZUPT_ECOL |
| 16510_chromosome | zur/yjbK | *Phytobacter diazotrophicus* | Pd-PT1 | BGBGBO_05268 | BAC0470\|zur/yjbK\|sp\|P0AC51\|ZUR_ECOLI | 88.304 | 171 | 20 | 0 | 1 | 171 | 1 | 171 | 2.17e-114 | 317 | 100 | BAC0470\|zur/yjbK\|sp\|P0AC51\|ZUR_ECOLI |

| | | | | | | | | | | | | | | | | | | |
|---|---|---|---|---|---|---|---|---|---|---|---|---|---|---|---|---|---|---|
| 16510_plasmid_1 | merA | *Phytobacter diazotrophicus* | Pd-PT1 | 1 | BJGIPM_0033 | sp\|P94702\|MERA_ENTAG | 99.465 | 561 | 3 | 0 | 1 | 561 | 1 | 561 | 0 | 1131 | 100 | sp\|P94702\|MERA_ENTAG |
| 16510_plasmid_1 | merC | *Phytobacter diazotrophicus* | Pd-PT1 | 1 | BJGIPM_0032 | BAC0664\|merC\|tr\|O66048\|O66048_PSEST | 80.142 | 141 | 28 | 0 | 1 | 141 | 1 | 141 | 2,01E-63 | 226 | 100 | BAC0664\|merC\|tr\|O66048\|O66048_PSEST |
| 16510_plasmid_1 | merD | *Phytobacter diazotrophicus* | Pd-PT1 | 1 | BJGIPM_0034 | sp\|P0A2Q7\|MERD_ENTAG | 100 | 121 | 0 | 0 | 1 | 121 | 1 | 121 | 1.72e-83 | 235 | 100 | sp\|P0A2Q7\|MERD_ENTAG |
| 16510_plasmid_1 | merE | *Phytobacter diazotrophicus* | Pd-PT1 | 1 | BJGIPM_0035 | BAC0672\|merE\|tr\|Q79BE4\|Q79BE4_PSEST | 96.154 | 78 | 3 | 0 | 1 | 78 | 1 | 78 | 2,00E-51 | 150 | 100 | BAC0672\|merE\|tr\|Q79BE4\|Q79BE4_PSEST |
| 16510_plasmid_1 | merP | *Phytobacter diazotrophicus* | Pd-PT1 | 1 | BJGIPM_0031 | sp\|P0A218\|MERP_ENTCL | 100 | 91 | 0 | 0 | 1 | 91 | 1 | 91 | 9,90E-49 | 182 | 100 | sp\|P0A218\|MERP_ENTCL |
| 16510_plasmid_1 | merR | *Phytobacter diazotrophicus* | Pd-PT1 | 1 | BJGIPM_0029 | BAC0689\|merR\|tr\|Q934S8\|Q934S8_THIFE | 88.742 | 151 | 17 | 0 | 1 | 151 | 1 | 151 | 1.76e-98 | 275 | 100 | BAC0689\|merR\|tr\|Q934S8\|Q934S8_THIFE |
| 16510_plasmid_1 | merT | *Phytobacter diazotrophicus* | Pd-PT1 | 1 | BJGIPM_0030 | sp\|P94700\|MERT_ENTAG | 100 | 120 | 0 | 0 | 2 | 121 | 7 | 126 | 2.75e-84 | 237 | 99 | sp\|P94700\|MERT_ENTAG |
| 16962_chromosome | acrA | *Phytobacter diazotrophicus* | Pd-PT2 | | LEIONO_04655 | BAC0005\|acrA\|sp\|P0AE06\|ACRA_ECOLI | 84.171 | 398 | 62 | 1 | 1 | 398 | 1 | 397 | 0 | 642 | 100 | BAC0005\|acrA\|sp\|P0AE06\|ACRA_ECOLI |
| 16962_chromosome | acrB | *Phytobacter diazotrophicus* | Pd-PT2 | | LEIONO_04656 | BAC0006\|acrB\|sp\|P31224\|ACRB_ECOLI | 89.323 | 1049 | 112 | 0 | 1 | 1049 | 1 | 1049 | 0 | 1909 | 100 | BAC0006\|acrB\|sp\|P31224\|ACRB_ECOLI |
| 16962_chromosome | acrD | *Phytobacter diazotrophicus* | Pd-PT2 | | LEIONO_01517 | BAC0563\|acrD\|tr\|Q8ZN77\|Q8ZN77_SALTY | 90.821 | 1035 | 95 | 0 | 1 | 1035 | 1 | 1035 | 0 | 1950 | 99 | BAC0563\|acrD\|tr\|Q8ZN77\|Q8ZN77_SALTY |
| 16962_chromosome | actP/yjcG | *Phytobacter diazotrophicus* | Pd-PT2 | | LEIONO_05520 | BAC0564\|actP/yjcG\|sp\|P32705\|ACTP_ECOL | 90.893 | 549 | 50 | 0 | 1 | 549 | 1 | 549 | 0 | 1010 | 100 | BAC0564\|actP/yjcG\|sp\|P32705\|ACTP_ECOLI |
| 16962_chromosome | arsB | *Phytobacter diazotrophicus* | Pd-PT2 | | LEIONO_03704 | BAC0577\|arsB\|sp\|P74985\|ARSB_YEREN | 90.676 | 429 | 40 | 0 | 1 | 429 | 1 | 429 | 0 | 767 | 100 | BAC0577\|arsB\|sp\|P74985\|ARSB_YEREN |
| 16962_chromosome | arsC | *Phytobacter diazotrophicus* | Pd-PT2 | | LEIONO_02684 | BAC0584\|arsC\|sp\|O50595\|ARSC_ACIMA | 92.199 | 141 | 11 | 0 | 1 | 141 | 1 | 141 | 1,37E-79 | 267 | 100 | BAC0584\|arsC\|sp\|O50595\|ARSC_ACIMA |
| 16962_chromosome | arsC | *Phytobacter diazotrophicus* | Pd-PT2 | | LEIONO_03703 | BAC0584\|arsC\|sp\|O50595\|ARSC_ACIMA | 83.688 | 141 | 23 | 0 | 1 | 141 | 1 | 141 | 8.91e-92 | 258 | 100 | BAC0584\|arsC\|sp\|O50595\|ARSC_ACIMA |
| 16962_chromosome | arsH | *Phytobacter diazotrophicus* | Pd-PT2 | | LEIONO_03706 | BAC0034\|arsH\|tr\|E8PS81\|E8PS81_YERPE | 91.81 | 232 | 19 | 0 | 1 | 232 | 1 | 232 | 2.06e-164 | 449 | 100 | BAC0034\|arsH\|tr\|E8PS81\|E8PS81_YERPE |
| 16962_chromosome | arsR | *Phytobacter diazotrophicus* | Pd-PT2 | | LEIONO_03705 | BAC0588\|arsR\|tr\|P74986\|P74986_YEREN | 82.178 | 101 | 17 | 1 | 1 | 100 | 1 | 101 | 6.64e-59 | 172 | 94 | BAC0588\|arsR\|tr\|P74986\|P74986_YEREN |
| 16962_chromosome | baeR | *Phytobacter diazotrophicus* | Pd-PT2 | | LEIONO_01843 | BAC0039\|baeR\|sp\|P69228\|BAER_ECOLI | 93.333 | 240 | 16 | 0 | 1 | 240 | 1 | 240 | 2,21E-152 | 459 | 100 | BAC0039\|baeR\|sp\|P69228\|BAER_ECOLI |
| 16962_chromosome | bcr | *Phytobacter diazotrophicus* | Pd-PT2 | | LEIONO_01755 | BAC0041\|bcr\|sp\|P28246\|BCR_ECOLI | 85.859 | 396 | 56 | 0 | 1 | 396 | 1 | 396 | 0 | 661 | 99 | BAC0041\|bcr\|sp\|P28246\|BCR_ECOLI |
| 16962_chromosome | bhsA/ycfR/com | *Phytobacter diazotrophicus* | Pd-PT2 | | LEIONO_02270 | BAC0049\|bhsA/ycfR/comC\|sp\|P0AB40\|BHSA | 80 | 85 | 17 | 0 | 1 | 85 | 1 | 85 | 3,83E-31 | 140 | 100 | BAC0049\|bhsA/ycfR/comC\|sp\|P0AB40\|BHSA_ |
| 16962_chromosome | chrA | *Phytobacter diazotrophicus* | Pd-PT2 | | LEIONO_02985 | tr\|A0ABN6LZT4\|A0ABN6LZT4_9ENTR | 100 | 459 | 0 | 0 | 1 | 459 | 1 | 459 | 0 | 901 | 100 | tr\|A0ABN6LZT4\|A0ABN6LZT4_9ENTR |
| 16962_chromosome | chrB | *Phytobacter diazotrophicus* | Pd-PT2 | | LEIONO_02984 | tr\|A0ABN6LZX9\|A0ABN6LZX9_9ENTR | 100 | 325 | 0 | 0 | 1 | 325 | 1 | 325 | 0 | 665 | 100 | tr\|A0ABN6LZX9\|A0ABN6LZX9_9ENTR |
| 16962_chromosome | copA | *Phytobacter diazotrophicus* | Pd-PT2 | | LEIONO_04634 | BAC0725\|copA\|sp\|Q59385\|COPA_ECOLI | 84.772 | 834 | 126 | 1 | 1 | 833 | 1 | 834 | 0 | 1390 | 100 | BAC0725\|copA\|sp\|Q59385\|COPA_ECOLI |
| 16962_chromosome | corA | *Phytobacter diazotrophicus* | Pd-PT2 | | LEIONO_05691 | BAC0641\|corA\|sp\|P0A2R8\|CORA_SALTY | 95.253 | 316 | 15 | 0 | 1 | 316 | 1 | 316 | 0 | 616 | 100 | BAC0641\|corA\|sp\|P0A2R8\|CORA_SALTY |
| 16962_chromosome | corC | *Phytobacter diazotrophicus* | Pd-PT2 | | LEIONO_04364 | BAC0088\|corC\|sp\|P0A2L3\|CORC_SALTY | 93.493 | 292 | 18 | 1 | 1 | 291 | 1 | 292 | 0 | 526 | 100 | BAC0088\|corC\|sp\|P0A2L3\|CORC_SALTY |
| 16962_chromosome | corD | *Phytobacter diazotrophicus* | Pd-PT2 | | LEIONO_05120 | BAC0644\|corD\|sp\|Q56017\|APAG_SALTY | 85.6 | 125 | 18 | 0 | 1 | 125 | 1 | 125 | 1,25E-61 | 221 | 100 | BAC0644\|corD\|sp\|Q56017\|APAG_SALTY |
| 16962_chromosome | cpxA | *Phytobacter diazotrophicus* | Pd-PT2 | | LEIONO_05814 | BAC0532\|cpxA\|tr\|C4WZK5\|C4WZK5_KLEPN | 94.53 | 457 | 25 | 0 | 1 | 457 | 1 | 457 | 0 | 822 | 100 | BAC0532\|cpxA\|tr\|C4WZK5\|C4WZK5_KLEPN |
| 16962_chromosome | cpxR | *Phytobacter diazotrophicus* | Pd-PT2 | | LEIONO_05813 | BAC0533\|cpxR\|tr\|C4WZK6\|C4WZK6_KLEPN | 96.121 | 232 | 9 | 0 | 1 | 232 | 1 | 232 | 4.62e-155 | 425 | 100 | BAC0533\|cpxR\|tr\|C4WZK6\|C4WZK6_KLEPN |
| 16962_chromosome | cueR/ybbI | *Phytobacter diazotrophicus* | Pd-PT2 | | LEIONO_04633 | BAC0105\|cueR/ybbI\|sp\|P0A9G4\|CUER_ECO | 84.328 | 134 | 21 | 0 | 1 | 134 | 1 | 134 | 2.51e-86 | 243 | 97 | BAC0105\|cueR/ybbI\|sp\|P0A9G4\|CUER_ECOL |
| 16962_chromosome | cutA | *Phytobacter diazotrophicus* | Pd-PT2 | | LEIONO_05487 | BAC0113\|cutA\|sp\|P69488\|CUTA_ECOLI | 80.392 | 102 | 20 | 0 | 6 | 107 | 11 | 112 | 8.94e-61 | 177 | 95 | BAC0113\|cutA\|sp\|P69488\|CUTA_ECOLI |
| 16962_chromosome | cutE/lnt | *Phytobacter diazotrophicus* | Pd-PT2 | | LEIONO_04365 | BAC0115\|cutE/lnt\|sp\|P23930\|LNT_ECOLI | 83.203 | 512 | 86 | 0 | 1 | 512 | 1 | 512 | 0 | 880 | 100 | BAC0115\|cutE/lnt\|sp\|P23930\|LNT_ECOLI |
| 16962_chromosome | dsbA | *Phytobacter diazotrophicus* | Pd-PT2 | | LEIONO_05875 | BAC0136\|dsbA\|sp\|P0AEG4\|DSBA_ECOLI | 80.769 | 208 | 39 | 1 | 1 | 207 | 1 | 208 | 3,51E-114 | 360 | 100 | BAC0136\|dsbA\|sp\|P0AEG4\|DSBA_ECOLI |
| 16962_chromosome | dsbB | *Phytobacter diazotrophicus* | Pd-PT2 | | LEIONO_03581 | BAC0137\|dsbB\|sp\|P0A6M2\|DSBB_ECOLI | 82.955 | 176 | 30 | 0 | 1 | 176 | 1 | 176 | 1.18e-112 | 313 | 100 | BAC0137\|dsbB\|sp\|P0A6M2\|DSBB_ECOLI |
| 16962_chromosome | dsbC | *Phytobacter diazotrophicus* | Pd-PT2 | | LEIONO_01036 | BAC0138\|dsbC\|sp\|P0AEG6\|DSBC_ECOLI | 82.278 | 237 | 41 | 1 | 1 | 237 | 1 | 236 | 1.87e-149 | 411 | 100 | BAC0138\|dsbC\|sp\|P0AEG6\|DSBC_ECOLI |
| 16962_chromosome | emmdR | *Phytobacter diazotrophicus* | Pd-PT2 | | LEIONO_02029 | BAC0146\|emmdR\|tr\|D5CJ69\|D5CJ69_ENTC | 89.542 | 459 | 48 | 0 | 1 | 459 | 1 | 459 | 0 | 825 | 99 | BAC0146\|emmdR\|tr\|D5CJ69\|D5CJ69_ENTCC |
| 16962_chromosome | emrA | *Phytobacter diazotrophicus* | Pd-PT2 | | LEIONO_01278 | BAC0147\|emrA\|sp\|P27303\|EMRA_ECOLI | 83.077 | 390 | 66 | 0 | 1 | 390 | 1 | 390 | 0 | 659 | 100 | BAC0147\|emrA\|sp\|P27303\|EMRA_ECOLI |
| 16962_chromosome | emrB | *Phytobacter diazotrophicus* | Pd-PT2 | | LEIONO_01277 | BAC0148\|emrB\|sp\|P0AEJ0\|EMRB_ECOLI | 94.024 | 502 | 30 | 0 | 1 | 502 | 1 | 502 | 0 | 939 | 98 | BAC0148\|emrB\|sp\|P0AEJ0\|EMRB_ECOLI |
| 16962_chromosome | emrD | *Phytobacter diazotrophicus* | Pd-PT2 | | LEIONO_00027 | BAC0149\|emrD\|sp\|P31442\|EMRD_ECOLI | 82.564 | 390 | 68 | 0 | 1 | 390 | 1 | 390 | 0 | 567 | 94 | BAC0149\|emrD\|sp\|P31442\|EMRD_ECOLI |
| 16962_chromosome | emrR | *Phytobacter diazotrophicus* | Pd-PT2 | | LEIONO_01279 | BAC0559\|emrR\|sp\|P0ACR9\|MPRA_ECOLI | 91.429 | 175 | 15 | 0 | 1 | 175 | 1 | 175 | 1,52E-105 | 335 | 99 | BAC0559\|emrR\|sp\|P0ACR9\|MPRA_ECOLI |
| 16962_chromosome | fabI | *Phytobacter diazotrophicus* | Pd-PT2 | | LEIONO_03165 | BAC0156\|fabI\|sp\|P0AEK4\|FABI_ECOLI | 93.893 | 262 | 16 | 0 | 1 | 262 | 1 | 262 | 0 | 510 | 100 | BAC0156\|fabI\|sp\|P0AEK4\|FABI_ECOLI |
| 16962_chromosome | fieF/yiip | *Phytobacter diazotrophicus* | Pd-PT2 | | LEIONO_05811 | BAC0167\|fieF/yiip\|sp\|P69380\|FIEF_ECOLI | 88.356 | 292 | 34 | 0 | 1 | 292 | 1 | 292 | 0 | 516 | 99 | BAC0167\|fieF/yiip\|sp\|P69380\|FIEF_ECOLI |
| 16962_chromosome | glpF | *Phytobacter diazotrophicus* | Pd-PT2 | | LEIONO_05798 | BAC0181\|glpF\|sp\|P0AER0\|GLPF_ECOLI | 89.362 | 282 | 29 | 1 | 1 | 282 | 1 | 281 | 0 | 515 | 100 | BAC0181\|glpF\|sp\|P0AER0\|GLPF_ECOLI |
| 16962_chromosome | ibpA | *Phytobacter diazotrophicus* | Pd-PT2 | | LEIONO_00017 | BAC0194\|ibpA\|sp\|P0C054\|IBPA_ECOLI | 94.161 | 137 | 8 | 0 | 1 | 137 | 1 | 137 | 9,34E-80 | 265 | 100 | BAC0194\|ibpA\|sp\|P0C054\|IBPA_ECOLI |
| 16962_chromosome | ibpB | *Phytobacter diazotrophicus* | Pd-PT2 | | LEIONO_00018 | BAC0195\|ibpB\|sp\|P0C058\|IBPB_ECOLI | 80.986 | 142 | 27 | 0 | 1 | 142 | 1 | 142 | 2,54E-70 | 244 | 100 | BAC0195\|ibpB\|sp\|P0C058\|IBPB_ECOLI |
| 16962_chromosome | iclR | *Phytobacter diazotrophicus* | Pd-PT2 | | LEIONO_05592 | BAC0196\|iclR\|sp\|P16528\|ICLR_ECOLI | 87.591 | 274 | 34 | 0 | 1 | 274 | 1 | 274 | 0 | 497 | 99 | BAC0196\|iclR\|sp\|P16528\|ICLR_ECOLI |
| 16962_chromosome | kexD | *Phytobacter diazotrophicus* | Pd-PT2 | | LEIONO_02605 | BAC0492\|kexD\|tr\|A6TA71\|A6TA71_KLEP7 | 86.017 | 1037 | 145 | 0 | 1 | 1037 | 1 | 1037 | 0 | 1835 | 99 | BAC0492\|kexD\|tr\|A6TA71\|A6TA71_KLEP7 |
| 16962_chromosome | kpnE | *Phytobacter diazotrophicus* | Pd-PT2 | | LEIONO_02704 | BAC0476\|kpnE\|tr\|C4X7Z3\|C4X7Z3_KLEPN | 81.667 | 120 | 22 | 0 | 1 | 120 | 1 | 120 | 1.63e-65 | 189 | 100 | BAC0476\|kpnE\|tr\|C4X7Z3\|C4X7Z3_KLEPN |
| 16962_chromosome | kpnF | *Phytobacter diazotrophicus* | Pd-PT2 | | LEIONO_02705 | BAC0477\|kpnF\|tr\|C4X7Z4\|C4X7Z4_KLEPN | 83.486 | 109 | 18 | 0 | 1 | 109 | 1 | 109 | 6.4e-63 | 182 | 100 | BAC0477\|kpnF\|tr\|C4X7Z4\|C4X7Z4_KLEPN |
| 16962_chromosome | kpnO | *Phytobacter diazotrophicus* | Pd-PT2 | | LEIONO_01737 | BAC0529\|kpnO\|tr\|C4XBC3\|C4XBC3_KLEPN | 82.667 | 375 | 53 | 3 | 1 | 373 | 1 | 365 | 0 | 607 | 100 | BAC0529\|kpnO\|tr\|C4XBC3\|C4XBC3_KLEPN |
| 16962_chromosome | marA | *Phytobacter diazotrophicus* | Pd-PT2 | | LEIONO_02786 | BAC0560\|marA\|sp\|P0ACH5\|MARA_ECOLI | 92.126 | 127 | 10 | 0 | 1 | 127 | 1 | 127 | 2,63E-71 | 245 | 100 | BAC0560\|marA\|sp\|P0ACH5\|MARA_ECOLI |
| 16962_chromosome | marR | *Phytobacter diazotrophicus* | Pd-PT2 | | LEIONO_02787 | BAC0561\|marR\|sp\|P27245\|MARR_ECOLI | 87.5 | 144 | 18 | 0 | 11 | 154 | 1 | 144 | 5,68E-79 | 266 | 94 | BAC0561\|marR\|sp\|P27245\|MARR_ECOLI |
| 16962_chromosome | mdfA/cmr | *Phytobacter diazotrophicus* | Pd-PT2 | | LEIONO_04170 | BAC0208\|mdfA/cmr\|sp\|P0AEY8\|MDFA_ECO | 87.286 | 409 | 52 | 0 | 1 | 409 | 1 | 409 | 0 | 716 | 99 | BAC0208\|mdfA/cmr\|sp\|P0AEY8\|MDFA_ECOL |
| 16962_chromosome | mdtB/yegN | *Phytobacter diazotrophicus* | Pd-PT2 | | LEIONO_01847 | BAC0211\|mdtB/yegN\|sp\|P76398\|MDTB_ECO | 90.288 | 1040 | 101 | 0 | 1 | 1040 | 1 | 1040 | 0 | 1839 | 100 | BAC0211\|mdtB/yegN\|sp\|P76398\|MDTB_ECOL |
| 16962_chromosome | mdtC/yegO | *Phytobacter diazotrophicus* | Pd-PT2 | | LEIONO_01846 | BAC0212\|mdtC/yegO\|sp\|P76399\|MDTC_EC | 89.756 | 1025 | 105 | 0 | 1 | 1025 | 1 | 1025 | 0 | 1823 | 100 | BAC0212\|mdtC/yegO\|sp\|P76399\|MDTC_ECO |
| 16962_chromosome | mdtG/yceE | *Phytobacter diazotrophicus* | Pd-PT2 | | LEIONO_02209 | BAC0215\|mdtG/yceE\|sp\|P25744\|MDTG_EC | 83.168 | 404 | 68 | 0 | 2 | 405 | 5 | 408 | 0 | 660 | 99 | BAC0215\|mdtG/yceE\|sp\|P25744\|MDTG_ECO |
| 16962_chromosome | mdtK/ydhE | *Phytobacter diazotrophicus* | Pd-PT2 | | LEIONO_02505 | BAC0218\|mdtK/ydhE\|sp\|P37340\|MDTK_ECO | 89.059 | 457 | 50 | 0 | 1 | 457 | 1 | 457 | 0 | 813 | 100 | BAC0218\|mdtK/ydhE\|sp\|P37340\|MDTK_ECOL |
| 16962_chromosome | mgtA | *Phytobacter diazotrophicus* | Pd-PT2 | | LEIONO_05353 | BAC0087\|mgtA\|sp\|P0ABB8\|ATMA_ECOLI | 85.128 | 901 | 131 | 1 | 1 | 901 | 1 | 898 | 0 | 1600 | 100 | BAC0087\|mgtA\|sp\|P0ABB8\|ATMA_ECOLI |
| 16962_chromosome | mntH/yfeP | *Phytobacter diazotrophicus* | Pd-PT2 | | LEIONO_01558 | BAC0251\|mntH/yfeP\|sp\|P0A769\|MNTH_ECO | 90.291 | 412 | 40 | 0 | 1 | 412 | 1 | 412 | 0 | 731 | 100 | BAC0251\|mntH/yfeP\|sp\|P0A769\|MNTH_ECOL |
| 16962_chromosome | mntP/yebN | *Phytobacter diazotrophicus* | Pd-PT2 | | LEIONO_03680 | BAC0252\|mntP/yebN\|sp\|P76264\|MNTP_ECO | 82.258 | 186 | 33 | 0 | 1 | 186 | 1 | 186 | 8.51e-113 | 315 | 99 | BAC0252\|mntP/yebN\|sp\|P76264\|MNTP_ECO |
| 16962_chromosome | mntR | *Phytobacter diazotrophicus* | Pd-PT2 | | LEIONO_04223 | BAC0253\|mntR\|sp\|P0A9F1\|MNTR_ECOLI | 89.542 | 153 | 15 | 1 | 1 | 152 | 1 | 153 | 6,73E-81 | 269 | 97 | BAC0253\|mntR\|sp\|P0A9F1\|MNTR_ECOLI |
| 16962_chromosome | modA | *Phytobacter diazotrophicus* | Pd-PT2 | | LEIONO_04281 | BAC0609\|modA\|sp\|P37329\|MODA_ECOLI | 83.529 | 255 | 42 | 0 | 1 | 255 | 1 | 255 | 2,40E-144 | 441 | 99 | BAC0609\|modA\|sp\|P37329\|MODA_ECOLI |
| 16962_chromosome | modB | *Phytobacter diazotrophicus* | Pd-PT2 | | LEIONO_04280 | BAC0610\|modB\|sp\|P0AF01\|MODB_ECOLI | 91.703 | 229 | 19 | 0 | 1 | 229 | 1 | 229 | 1.23e-140 | 388 | 100 | BAC0610\|modB\|sp\|P0AF01\|MODB_ECOLI |
| 16962_chromosome | modC | *Phytobacter diazotrophicus* | Pd-PT2 | | LEIONO_04279 | BAC0611\|modC\|sp\|P09833\|MODC_ECOLI | 85.795 | 352 | 50 | 0 | 1 | 352 | 1 | 352 | 0 | 582 | 100 | BAC0611\|modC\|sp\|P09833\|MODC_ECOLI |
| 16962_chromosome | modE | *Phytobacter diazotrophicus* | Pd-PT2 | | LEIONO_04284 | BAC0608\|modE\|sp\|P0A9G8\|MODE_ECOLI | 82.443 | 262 | 46 | 0 | 1 | 262 | 1 | 262 | 6.65e-142 | 394 | 100 | BAC0608\|modE\|sp\|P0A9G8\|MODE_ECOLI |
| 16962_chromosome | ncrA | *Phytobacter diazotrophicus* | Pd-PT2 | | LEIONO_02980 | BAC0263\|ncrA\|tr\|Q06VT3\|Q06VT3_9BACT | 100 | 432 | 0 | 0 | 1 | 432 | 1 | 432 | 0 | 865 | 100 | BAC0263\|ncrA\|tr\|Q06VT3\|Q06VT3_9BACT |
| 16962_chromosome | ncrB | *Phytobacter diazotrophicus* | Pd-PT2 | | LEIONO_02979 | BAC0264\|ncrB\|tr\|Q06VT2\|Q06VT2_9BACT | 100 | 89 | 0 | 0 | 1 | 89 | 1 | 89 | 1.15e-61 | 177 | 100 | BAC0264\|ncrB\|tr\|Q06VT2\|Q06VT2_9BACT |
| 16962_chromosome | ncrC | *Phytobacter diazotrophicus* | Pd-PT2 | | LEIONO_02978 | BAC0265\|ncrC\|tr\|D5CKG5\|D5CKG5_ENTCC | 100 | 376 | 0 | 0 | 1 | 376 | 1 | 376 | 0 | 768 | 100 | BAC0265\|ncrC\|tr\|D5CKG5\|D5CKG5_ENTCC |
| 16962_chromosome | ncrY | *Phytobacter diazotrophicus* | Pd-PT2 | | LEIONO_02977 | BAC0266\|ncrY\|tr\|Q06VT0\|Q06VT0_9BACT | 100 | 136 | 0 | 0 | 1 | 136 | 5 | 140 | 1,67E-85 | 282 | 100 | BAC0266\|ncrY\|tr\|Q06VT0\|Q06VT0_9BACT |
| 16962_chromosome | nfsA | *Phytobacter diazotrophicus* | Pd-PT2 | | LEIONO_04155 | BAC0540\|nfsA\|sp\|P17117\|NFSA_ECOLI | 81.667 | 240 | 44 | 0 | 1 | 240 | 1 | 240 | 5,54E-129 | 397 | 100 | BAC0540\|nfsA\|sp\|P17117\|NFSA_ECOLI |
| 16962_chromosome | nikA | *Phytobacter diazotrophicus* | Pd-PT2 | | LEIONO_00314 | BAC0270\|nikA\|sp\|P33590\|NIKA_ECOLI | 80.88 | 523 | 100 | 0 | 1 | 523 | 2 | 524 | 0 | 899 | 100 | BAC0270\|nikA\|sp\|P33590\|NIKA_ECOLI |
| 16962_chromosome | nikB | *Phytobacter diazotrophicus* | Pd-PT2 | | LEIONO_00313 | BAC0271\|nikB\|sp\|P33591\|NIKB_ECOLI | 84.395 | 314 | 49 | 0 | 1 | 314 | 1 | 314 | 0 | 549 | 100 | BAC0271\|nikB\|sp\|P33591\|NIKB_ECOLI |
| 16962_chromosome | nikC | *Phytobacter diazotrophicus* | Pd-PT2 | | LEIONO_00312 | BAC0272\|nikC\|sp\|P0AFA9\|NIKC_ECOLI | 84.477 | 277 | 43 | 0 | 1 | 277 | 1 | 277 | 5.59e-163 | 449 | 100 | BAC0272\|nikC\|sp\|P0AFA9\|NIKC_ECOLI |
| 16962_chromosome | nikR | *Phytobacter diazotrophicus* | Pd-PT2 | | LEIONO_00309 | BAC0275\|nikR\|sp\|P0A6Z6\|NIKR_ECOLI | 82.576 | 132 | 23 | 0 | 1 | 132 | 1 | 132 | 1.74e-68 | 199 | 89 | BAC0275\|nikR\|sp\|P0A6Z6\|NIKR_ECOLI |
| 16962_chromosome | oqxA | *Phytobacter diazotrophicus* | Pd-PT2 | | LEIONO_03444 | BAC0294\|oqxA\|tr\|Q69HW3\|Q69HW3_ECOL | 90.537 | 391 | 37 | 0 | 1 | 391 | 1 | 391 | 0 | 683 | 100 | BAC0294\|oqxA\|tr\|Q69HW3\|Q69HW3_ECOLX |
| 16962_chromosome | oqxB | *Phytobacter diazotrophicus* | Pd-PT2 | | LEIONO_03445 | BAC0295\|oqxB\|tr\|Q69HW2\|Q69HW2_ECOL | 96.952 | 1050 | 32 | 0 | 1 | 1050 | 1 | 1050 | 0 | 2056 | 100 | BAC0295\|oqxB\|tr\|Q69HW2\|Q69HW2_ECOLX |
| 16962_chromosome | ostA/lptD | *Phytobacter diazotrophicus* | Pd-PT2 | | LEIONO_05116 | BAC0296\|ostA/lptD\|sp\|P31554\|LPTD_ECOLI | 81.783 | 785 | 138 | 4 | 9 | 789 | 1 | 784 | 0 | 1358 | 99 | BAC0296\|ostA/lptD\|sp\|P31554\|LPTD_ECOLI |
| 16962_chromosome | oxyRkp | *Phytobacter diazotrophicus* | Pd-PT2 | | LEIONO_05759 | BAC0536\|oxyRkp\|tr\|C4WZN6\|C4WZN6_KLE | 97.705 | 305 | 7 | 0 | 1 | 305 | 1 | 305 | 0 | 611 | 100 | BAC0536\|oxyRkp\|tr\|C4WZN6\|C4WZN6_KLEP |
| 16962_chromosome | pcoA | *Phytobacter diazotrophicus* | Pd-PT2 | | LEIONO_02160 | BAC0303\|pcoA\|sp\|Q47452\|PCOA_ECOLX | 100 | 605 | 0 | 0 | 1 | 605 | 1 | 605 | 0 | 1255 | 100 | BAC0303\|pcoA\|sp\|Q47452\|PCOA_ECOLX |
| 16962_chromosome | pcoB | *Phytobacter diazotrophicus* | Pd-PT2 | | LEIONO_02161 | BAC0304\|pcoB\|sp\|Q47453\|PCOB_ECOLX | 99.662 | 296 | 1 | 0 | 3 | 298 | 1 | 296 | 0 | 605 | 99 | BAC0304\|pcoB\|sp\|Q47453\|PCOB_ECOLX |
| 16962_chromosome | pcoC | *Phytobacter diazotrophicus* | Pd-PT2 | | LEIONO_02162 | BAC0305\|pcoC\|sp\|Q47454\|PCOC_ECOLX | 100 | 126 | 0 | 0 | 1 | 126 | 1 | 126 | 1,04E-75 | 256 | 100 | BAC0305\|pcoC\|sp\|Q47454\|PCOC_ECOLX |
| 16962_chromosome | pcoD | *Phytobacter diazotrophicus* | Pd-PT2 | | LEIONO_02163 | BAC0306\|pcoD\|sp\|Q47455\|PCOD_ECOLX | 100 | 309 | 0 | 0 | 1 | 309 | 1 | 309 | 0 | 612 | 100 | BAC0306\|pcoD\|sp\|Q47455\|PCOD_ECOLX |
| 16962_chromosome | pcoE | *Phytobacter diazotrophicus* | Pd-PT2 | | LEIONO_02166 | BAC0307\|pcoE\|sp\|Q47459\|PCOE_ECOLX | 90.972 | 144 | 13 | 0 | 1 | 144 | 1 | 144 | 1.94e-83 | 237 | 100 | BAC0307\|pcoE\|sp\|Q47459\|PCOE_ECOLX |
| 16962_chromosome | pcoR | *Phytobacter diazotrophicus* | Pd-PT2 | | LEIONO_02164 | BAC0308\|pcoR\|sp\|Q47456\|PCOR_ECOLX | 100 | 226 | 0 | 0 | 1 | 226 | 1 | 226 | 6,75E-153 | 457 | 100 | BAC0308\|pcoR\|sp\|Q47456\|PCOR_ECOLX |
| 16962_chromosome | pcoS | *Phytobacter diazotrophicus* | Pd-PT2 | | LEIONO_02165 | BAC0309\|pcoS\|sp\|Q47457\|PCOS_ECOLX | 98.712 | 466 | 6 | 0 | 1 | 466 | 1 | 466 | 0 | 945 | 100 | BAC0309\|pcoS\|sp\|Q47457\|PCOS_ECOLX |
| 16962_chromosome | phoB | *Phytobacter diazotrophicus* | Pd-PT2 | | LEIONO_02288 | BAC0530\|phoB\|tr\|C4X6T6\|C4X6T6_KLEPN | 90.991 | 222 | 20 | 0 | 1 | 222 | 15 | 236 | 3,26E-136 | 417 | 99 | BAC0530\|phoB\|tr\|C4X6T6\|C4X6T6_KLEPN |
| 16962_chromosome | phoR | *Phytobacter diazotrophicus* | Pd-PT2 | | LEIONO_02287 | BAC0531\|phoR\|tr\|C4X6T5\|C4X6T5_KLEPN | 81.59 | 478 | 87 | 1 | 1 | 477 | 5 | 482 | 0 | 827 | 99 | BAC0531\|phoR\|tr\|C4X6T5\|C4X6T5_KLEPN |
| 16962_chromosome | pitA | *Phytobacter diazotrophicus* | Pd-PT2 | | LEIONO_00264 | BAC0312\|pitA\|sp\|P0AFJ7\|PITA_ECOLI | 85.972 | 499 | 69 | 1 | 1 | 498 | 1 | 499 | 0 | 846 | 100 | BAC0312\|pitA\|sp\|P0AFJ7\|PITA_ECOLI |
| 16962_chromosome | pstA | *Phytobacter diazotrophicus* | Pd-PT2 | | LEIONO_05916 | BAC0315\|pstA\|sp\|P07654\|PSTA_ECOLI | 91.525 | 295 | 25 | 0 | 1 | 295 | 1 | 295 | 0 | 544 | 100 | BAC0315\|pstA\|sp\|P07654\|PSTA_ECOLI |
| 16962_chromosome | pstB | *Phytobacter diazotrophicus* | Pd-PT2 | | LEIONO_05917 | BAC0316\|pstB\|sp\|P0AAH0\|PSTB_ECOLI | 97.276 | 257 | 7 | 0 | 1 | 257 | 1 | 257 | 0 | 526 | 100 | BAC0316\|pstB\|sp\|P0AAH0\|PSTB_ECOLI |
| 16962_chromosome | pstC | *Phytobacter diazotrophicus* | Pd-PT2 | | LEIONO_05915 | BAC0317\|pstC\|sp\|P0AGH8\|PSTC_ECOLI | 94.984 | 319 | 16 | 0 | 1 | 319 | 1 | 319 | 0 | 594 | 100 | BAC0317\|pstC\|sp\|P0AGH8\|PSTC_ECOLI |
| 16962_chromosome | pstS | *Phytobacter diazotrophicus* | Pd-PT2 | | LEIONO_05914 | BAC0318\|pstS\|sp\|P0AG82\|PSTS_ECOLI | 87.861 | 346 | 42 | 0 | 1 | 346 | 1 | 346 | 0 | 602 | 100 | BAC0318\|pstS\|sp\|P0AG82\|PSTS_ECOLI |
| 16962_chromosome | rcnR/yohL | *Phytobacter diazotrophicus* | Pd-PT2 | | LEIONO_01436 | BAC0332\|rcnR/yohL\|sp\|P64530\|RCNR_ECO | 87.778 | 90 | 11 | 0 | 1 | 90 | 1 | 90 | 2,23E-39 | 161 | 100 | BAC0332\|rcnR/yohL\|sp\|P64530\|RCNR_ECOL |

| | | | | | | | | | | | | | | | | | | |
|---|---|---|---|---|---|---|---|---|---|---|---|---|---|---|---|---|---|---|
| 16962_chromosome | robA | *Phytobacter diazotrophicus* | Pd-PT2 | | LEIONO_05185 | BAC0334\|robA\|sp\|P0ACI0\|ROB_ECOLI | 81.661 | 289 | 53 | 0 | 1 | 289 | 1 | 289 | 0 | 496 | 100 | BAC0334\|robA\|sp\|P0ACI0\|ROB_ECOLI |
| 16962_chromosome | rpoS | *Phytobacter diazotrophicus* | Pd-PT2 | | LEIONO_01187 | BAC0335\|rpoS\|sp\|P35540\|RPOS_SHIFL | 98.788 | 330 | 4 | 0 | 1 | 330 | 1 | 330 | 0 | 652 | 100 | BAC0335\|rpoS\|sp\|P35540\|RPOS_SHIFL |
| 16962_chromosome | silA | *Phytobacter diazotrophicus* | Pd-PT2 | | LEIONO_02153 | BAC0341\|silA\|sp\|Q9ZHC9\|SILA_SALTM | 99.237 | 1048 | 8 | 0 | 1 | 1048 | 1 | 1048 | 0 | 2106 | 100 | BAC0341\|silA\|sp\|Q9ZHC9\|SILA_SALTM |
| 16962_chromosome | silB | *Phytobacter diazotrophicus* | Pd-PT2 | | LEIONO_02152 | BAC0342\|silB\|sp\|Q9ZHD0\|SILB_SALTM | 96.977 | 430 | 13 | 0 | 1 | 430 | 1 | 430 | 0 | 862 | 100 | BAC0342\|silB\|sp\|Q9ZHD0\|SILB_SALTM |
| 16962_chromosome | silC | *Phytobacter diazotrophicus* | Pd-PT2 | | LEIONO_02150 | BAC0343\|silC\|sp\|Q9ZHD2\|SILC_SALTM | 99.349 | 461 | 3 | 0 | 1 | 461 | 1 | 461 | 0 | 931 | 100 | BAC0343\|silC\|sp\|Q9ZHD2\|SILC_SALTM |
| 16962_chromosome | silE | *Phytobacter diazotrophicus* | Pd-PT2 | | LEIONO_02147 | BAC0344\|silE\|sp\|Q9Z4N3\|SILE_SALTM | 92.308 | 143 | 11 | 0 | 1 | 143 | 1 | 143 | 6,07E-81 | 268 | 100 | BAC0344\|silE\|sp\|Q9Z4N3\|SILE_SALTM |
| 16962_chromosome | silF | *Phytobacter diazotrophicus* | Pd-PT2 | | LEIONO_02151 | tr\|R4WBT7\|R4WBT7_KLEPN | 99.145 | 117 | 1 | 0 | 1 | 117 | 1 | 117 | 1.41e-84 | 237 | 100 | tr\|R4WBT7\|R4WBT7_KLEPN |
| 16962_chromosome | silP | *Phytobacter diazotrophicus* | Pd-PT2 | | LEIONO_02155 | BAC0346\|silP\|sp\|Q9ZHC7\|SILP_SALTM | 96.324 | 816 | 27 | 2 | 1 | 815 | 11 | 824 | 0 | 1590 | 100 | BAC0346\|silP\|sp\|Q9ZHC7\|SILP_SALTM |
| 16962_chromosome | silR | *Phytobacter diazotrophicus* | Pd-PT2 | | LEIONO_02149 | BAC0347\|silR\|sp\|Q9ZHD3\|SILR_SALTM | 95.175 | 228 | 9 | 2 | 1 | 226 | 1 | 228 | 1,20E-138 | 424 | 100 | BAC0347\|silR\|sp\|Q9ZHD3\|SILR_SALTM |
| 16962_chromosome | silS | *Phytobacter diazotrophicus* | Pd-PT2 | | LEIONO_02148 | BAC0348\|silS\|sp\|Q9ZHD4\|SILS_SALTM | 93.737 | 495 | 27 | 3 | 1 | 491 | 1 | 495 | 0 | 932 | 100 | BAC0348\|silS\|sp\|Q9ZHD4\|SILS_SALTM |
| 16962_chromosome | smdA | *Phytobacter diazotrophicus* | Pd-PT2 | | LEIONO_04687 | BAC0353\|smdA\|tr\|A7VN01\|A7VN01_SERMA | 81.261 | 587 | 110 | 0 | 1 | 587 | 1 | 587 | 0 | 951 | 100 | BAC0353\|smdA\|tr\|A7VN01\|A7VN01_SERMA |
| 16962_chromosome | sodA | *Phytobacter diazotrophicus* | Pd-PT2 | | LEIONO_05818 | BAC0368\|sodA\|sp\|P00448\|SODM_ECOLI | 97.087 | 206 | 6 | 0 | 1 | 206 | 1 | 206 | 1,32E-136 | 417 | 100 | BAC0368\|sodA\|sp\|P00448\|SODM_ECOLI |
| 16962_chromosome | sodB | *Phytobacter diazotrophicus* | Pd-PT2 | | LEIONO_02516 | BAC0707\|sodB\|sp\|P0AGD3\|SODF_ECOLI | 90.674 | 193 | 18 | 0 | 1 | 193 | 1 | 193 | 2,05E-117 | 367 | 100 | BAC0707\|sodB\|sp\|P0AGD3\|SODF_ECOLI |
| 16962_chromosome | soxR | *Phytobacter diazotrophicus* | Pd-PT2 | | LEIONO_05533 | BAC0370\|soxR\|sp\|P0ACS2\|SOXR_ECOLI | 88.816 | 152 | 17 | 0 | 1 | 152 | 1 | 152 | 7,89E-86 | 281 | 100 | BAC0370\|soxR\|sp\|P0ACS2\|SOXR_ECOLI |
| 16962_chromosome | soxS | *Phytobacter diazotrophicus* | Pd-PT2 | | LEIONO_05534 | BAC0371\|soxS\|sp\|P0A9E2\|SOXS_ECOLI | 90.476 | 105 | 10 | 0 | 1 | 105 | 1 | 105 | 3.8e-69 | 197 | 98 | BAC0371\|soxS\|sp\|P0A9E2\|SOXS_ECOLI |
| 16962_chromosome | sugE | *Phytobacter diazotrophicus* | Pd-PT2 | | LEIONO_05469 | BAC0378\|sugE\|sp\|P69937\|SUGE_ECOLI | 87.5 | 104 | 13 | 0 | 1 | 104 | 1 | 104 | 3.32e-59 | 172 | 99 | BAC0378\|sugE\|sp\|P69937\|SUGE_ECOLI |
| 16962_chromosome | tolC | *Phytobacter diazotrophicus* | Pd-PT2 | | LEIONO_00818 | BAC0393\|tolC\|sp\|P02930\|TOLC_ECOLI | 86.57 | 484 | 61 | 2 | 1 | 480 | 1 | 484 | 0 | 823 | 99 | BAC0393\|tolC\|sp\|P02930\|TOLC_ECOLI |
| 16962_chromosome | ychH | *Phytobacter diazotrophicus* | Pd-PT2 | | LEIONO_03272 | BAC0434\|ychH\|sp\|P0AB49\|YCHH_ECOLI | 86.957 | 92 | 11 | 1 | 1 | 91 | 1 | 92 | 1,89E-30 | 139 | 100 | BAC0434\|ychH\|sp\|P0AB49\|YCHH_ECOLI |
| 16962_chromosome | yieF | *Phytobacter diazotrophicus* | Pd-PT2 | | LEIONO_05924 | BAC0541\|yieF\|sp\|P0AGE6\|YIEF_ECOLI | 86.631 | 187 | 25 | 0 | 1 | 187 | 1 | 187 | 2.62e-122 | 338 | 99 | BAC0541\|yieF\|sp\|P0AGE6\|YIEF_ECOLI |
| 16962_chromosome | zntR/yhdM | *Phytobacter diazotrophicus* | Pd-PT2 | | LEIONO_00483 | BAC0462\|zntR/yhdM\|sp\|P0ACS5\|ZNTR_EC | 86.861 | 137 | 18 | 0 | 1 | 137 | 1 | 137 | 9.85e-90 | 252 | 99 | BAC0462\|zntR/yhdM\|sp\|P0ACS5\|ZNTR_ECO |
| 16962_chromosome | znuB/yebI | *Phytobacter diazotrophicus* | Pd-PT2 | | LEIONO_03768 | BAC0464\|znuB/yebI\|sp\|P39832\|ZNUB_ECO | 93.487 | 261 | 17 | 0 | 1 | 261 | 1 | 261 | 2,13E-159 | 479 | 100 | BAC0464\|znuB/yebI\|sp\|P39832\|ZNUB_ECOL |
| 16962_chromosome | znuC/yebM | *Phytobacter diazotrophicus* | Pd-PT2 | | LEIONO_03767 | BAC0465\|znuC/yebM\|sp\|P0A9X1\|ZNUC_EC | 88.4 | 250 | 29 | 0 | 1 | 250 | 1 | 250 | 5,21E-150 | 452 | 99 | BAC0465\|znuC/yebM\|sp\|P0A9X1\|ZNUC_EC |
| 16962_chromosome | zraR/hydH | *Phytobacter diazotrophicus* | Pd-PT2 | | LEIONO_04487 | BAC0467\|zraR/hydH\|sp\|P14375\|ZRAR_EC | 87.5 | 8 | 1 | 0 | 6 | 13 | 320 | 327 | 6 | 18.1 | 93 | BAC0467\|zraR/hydH\|sp\|P14375\|ZRAR_ECOL |
| 16962_chromosome | zraR/hydH | *Phytobacter diazotrophicus* | Pd-PT2 | | LEIONO_05607 | BAC0467\|zraR/hydH\|sp\|P14375\|ZRAR_EC | 83.521 | 443 | 71 | 1 | 1 | 443 | 1 | 441 | 0 | 746 | 100 | BAC0467\|zraR/hydH\|sp\|P14375\|ZRAR_ECOL |
| 16962_chromosome | zupT/ygiE | *Phytobacter diazotrophicus* | Pd-PT2 | | LEIONO_00814 | BAC0469\|zupT/ygiE\|sp\|P0A8H3\|ZUPT_ECO | 88.803 | 259 | 27 | 1 | 1 | 259 | 1 | 257 | 9,00E-142 | 431 | 100 | BAC0469\|zupT/ygiE\|sp\|P0A8H3\|ZUPT_ECOL |
| 16962_chromosome | zur/yjbK | *Phytobacter diazotrophicus* | Pd-PT2 | | LEIONO_05553 | BAC0470\|zur/yjbK\|sp\|P0AC51\|ZUR_ECOLI | 88.304 | 171 | 20 | 0 | 1 | 171 | 1 | 171 | 2.17e-114 | 317 | 100 | BAC0470\|zur/yjbK\|sp\|P0AC51\|ZUR_ECOLI |
| 17102_plasmid_0 | arsA | *Phytobacter ursingii* | Pu-PT4b | 4 | JGKHHJ_0178 | BAC0030\|arsA\|sp\|P52145\|ARSA2_ECOLX | 99.142 | 583 | 5 | 0 | 1 | 583 | 1 | 583 | 0 | 1181 | 100 | BAC0030\|arsA\|sp\|P52145\|ARSA2_ECOLX |
| 17102_plasmid_0 | arsB | *Phytobacter ursingii* | Pu-PT4b | 4 | JGKHHJ_0179 | BAC0576\|arsB\|sp\|P52146\|ARSB2_ECOLX | 99.534 | 429 | 2 | 0 | 1 | 429 | 1 | 429 | 0 | 822 | 100 | BAC0576\|arsB\|sp\|P52146\|ARSB2_ECOLX |
| 17102_plasmid_0 | arsC | *Phytobacter ursingii* | Pu-PT4b | 4 | JGKHHJ_0180 | BAC0583\|arsC\|sp\|P52147\|ARSC2_ECOLX | 99.291 | 141 | 1 | 0 | 1 | 141 | 1 | 141 | 1.43e-102 | 285 | 100 | BAC0583\|arsC\|sp\|P52147\|ARSC2_ECOLX |
| 17102_plasmid_0 | arsD | *Phytobacter ursingii* | Pu-PT4b | 4 | JGKHHJ_0177 | BAC0587\|arsD\|sp\|P52148\|ARSD2_ECOLX | 98.333 | 120 | 2 | 0 | 1 | 120 | 1 | 120 | 1,76E-71 | 245 | 100 | BAC0587\|arsD\|sp\|P52148\|ARSD2_ECOLX |
| 17102_plasmid_0 | arsR | *Phytobacter ursingii* | Pu-PT4b | 4 | JGKHHJ_0176 | BAC0591\|arsR\|sp\|P52144\|ARSR2_ECOLX | 100 | 117 | 0 | 0 | 1 | 117 | 1 | 117 | 2.09e-84 | 237 | 100 | BAC0591\|arsR\|sp\|P52144\|ARSR2_ECOLX |
| 17102_plasmid_0 | merA | *Phytobacter ursingii* | Pu-PT4b | 4 | JGKHHJ_0034 | sp\|P94702\|MERA_ENTAG | 99.643 | 561 | 2 | 0 | 1 | 561 | 1 | 561 | 0 | 1133 | 100 | sp\|P94702\|MERA_ENTAG |
| 17102_plasmid_0 | merC | *Phytobacter ursingii* | Pu-PT4b | 4 | JGKHHJ_0035 | BAC0664\|merC\|tr\|O66048\|O66048_PSEST | 80.142 | 141 | 28 | 0 | 1 | 141 | 1 | 141 | 2,01E-63 | 226 | 100 | BAC0664\|merC\|tr\|O66048\|O66048_PSEST |
| 17102_plasmid_0 | merD | *Phytobacter ursingii* | Pu-PT4b | 4 | JGKHHJ_0033 | sp\|P0A2Q7\|MERD_ENTAG | 100 | 121 | 0 | 0 | 1 | 121 | 1 | 121 | 1.72e-83 | 235 | 100 | sp\|P0A2Q7\|MERD_ENTAG |
| 17102_plasmid_0 | merE | *Phytobacter ursingii* | Pu-PT4b | 4 | JGKHHJ_0032 | BAC0672\|merE\|tr\|Q79BE4\|Q79BE4_PSEST | 96.154 | 78 | 3 | 0 | 1 | 78 | 1 | 78 | 2,00E-51 | 150 | 100 | BAC0672\|merE\|tr\|Q79BE4\|Q79BE4_PSEST |
| 17102_plasmid_0 | merP | *Phytobacter ursingii* | Pu-PT4b | 4 | JGKHHJ_0036 | sp\|P0A218\|MERP_ENTCL | 100 | 91 | 0 | 0 | 1 | 91 | 1 | 91 | 9,90E-49 | 182 | 100 | sp\|P0A218\|MERP_ENTCL |
| 17102_plasmid_0 | merR | *Phytobacter ursingii* | Pu-PT4b | 4 | JGKHHJ_0038 | BAC0689\|merR\|tr\|Q934S8\|Q934S8_THIFE | 88.742 | 151 | 17 | 0 | 1 | 151 | 1 | 151 | 1.76e-98 | 275 | 100 | BAC0689\|merR\|tr\|Q934S8\|Q934S8_THIFE |
| 17102_plasmid_0 | merT | *Phytobacter ursingii* | Pu-PT4b | 4 | JGKHHJ_0037 | sp\|P94700\|MERT_ENTAG | 100 | 120 | 0 | 0 | 2 | 121 | 7 | 126 | 2.75e-84 | 237 | 99 | sp\|P94700\|MERT_ENTAG |
| 17102_plasmid_0 | pcoA | *Phytobacter ursingii* | Pu-PT4b | 4 | JGKHHJ_0102 | BAC0303\|pcoA\|sp\|Q47452\|PCOA_ECOLX | 100 | 605 | 0 | 0 | 1 | 605 | 1 | 605 | 0 | 1255 | 100 | BAC0303\|pcoA\|sp\|Q47452\|PCOA_ECOLX |
| 17102_plasmid_0 | pcoB | *Phytobacter ursingii* | Pu-PT4b | 4 | JGKHHJ_0101 | BAC0304\|pcoB\|sp\|Q47453\|PCOB_ECOLX | 99.662 | 296 | 1 | 0 | 1 | 296 | 1 | 296 | 0 | 607 | 100 | BAC0304\|pcoB\|sp\|Q47453\|PCOB_ECOLX |
| 17102_plasmid_0 | pcoC | *Phytobacter ursingii* | Pu-PT4b | 4 | JGKHHJ_0100 | BAC0305\|pcoC\|sp\|Q47454\|PCOC_ECOLX | 100 | 126 | 0 | 0 | 1 | 126 | 1 | 126 | 1,04E-75 | 256 | 100 | BAC0305\|pcoC\|sp\|Q47454\|PCOC_ECOLX |
| 17102_plasmid_0 | pcoD | *Phytobacter ursingii* | Pu-PT4b | 4 | JGKHHJ_0099 | BAC0306\|pcoD\|sp\|Q47455\|PCOD_ECOLX | 100 | 309 | 0 | 0 | 1 | 309 | 1 | 309 | 0 | 612 | 100 | BAC0306\|pcoD\|sp\|Q47455\|PCOD_ECOLX |
| 17102_plasmid_0 | pcoE | *Phytobacter ursingii* | Pu-PT4b | 4 | JGKHHJ_0096 | BAC0307\|pcoE\|sp\|Q47459\|PCOE_ECOLX | 90.972 | 144 | 13 | 0 | 1 | 144 | 1 | 144 | 1.94e-83 | 237 | 100 | BAC0307\|pcoE\|sp\|Q47459\|PCOE_ECOLX |
| 17102_plasmid_0 | pcoR | *Phytobacter ursingii* | Pu-PT4b | 4 | JGKHHJ_0098 | BAC0308\|pcoR\|sp\|Q47456\|PCOR_ECOLX | 100 | 226 | 0 | 0 | 1 | 226 | 1 | 226 | 6,75E-153 | 457 | 100 | BAC0308\|pcoR\|sp\|Q47456\|PCOR_ECOLX |
| 17102_plasmid_0 | pcoS | *Phytobacter ursingii* | Pu-PT4b | 4 | JGKHHJ_0097 | BAC0309\|pcoS\|sp\|Q47457\|PCOS_ECOLX | 98.712 | 466 | 6 | 0 | 1 | 466 | 1 | 466 | 0 | 945 | 100 | BAC0309\|pcoS\|sp\|Q47457\|PCOS_ECOLX |
| 17102_plasmid_0 | silA | *Phytobacter ursingii* | Pu-PT4b | 4 | JGKHHJ_0109 | BAC0341\|silA\|sp\|Q9ZHC9\|SILA_SALTM | 99.141 | 1048 | 9 | 0 | 1 | 1048 | 1 | 1048 | 0 | 2103 | 100 | BAC0341\|silA\|sp\|Q9ZHC9\|SILA_SALTM |
| 17102_plasmid_0 | silB | *Phytobacter ursingii* | Pu-PT4b | 4 | JGKHHJ_0110 | BAC0342\|silB\|sp\|Q9ZHD0\|SILB_SALTM | 96.047 | 430 | 17 | 0 | 1 | 430 | 1 | 430 | 0 | 857 | 100 | BAC0342\|silB\|sp\|Q9ZHD0\|SILB_SALTM |
| 17102_plasmid_0 | silC | *Phytobacter ursingii* | Pu-PT4b | 4 | JGKHHJ_0112 | BAC0343\|silC\|sp\|Q9ZHD2\|SILC_SALTM | 96.746 | 461 | 15 | 0 | 1 | 461 | 1 | 461 | 0 | 908 | 100 | BAC0343\|silC\|sp\|Q9ZHD2\|SILC_SALTM |
| 17102_plasmid_0 | silE | *Phytobacter ursingii* | Pu-PT4b | 4 | JGKHHJ_0115 | BAC0344\|silE\|sp\|Q9Z4N3\|SILE_SALTM | 86.014 | 143 | 20 | 0 | 1 | 143 | 1 | 143 | 3,92E-72 | 248 | 100 | BAC0344\|silE\|sp\|Q9Z4N3\|SILE_SALTM |
| 17102_plasmid_0 | silF | *Phytobacter ursingii* | Pu-PT4b | 4 | JGKHHJ_0111 | tr\|R4WBT7\|R4WBT7_KLEPN | 97.436 | 117 | 3 | 0 | 1 | 117 | 1 | 117 | 1.37e-82 | 232 | 100 | tr\|R4WBT7\|R4WBT7_KLEPN |
| 17102_plasmid_0 | silP | *Phytobacter ursingii* | Pu-PT4b | 4 | JGKHHJ_0107 | BAC0346\|silP\|sp\|Q9ZHC7\|SILP_SALTM | 98.403 | 814 | 12 | 1 | 1 | 813 | 11 | 824 | 0 | 1629 | 100 | BAC0346\|silP\|sp\|Q9ZHC7\|SILP_SALTM |
| 17102_plasmid_0 | silR | *Phytobacter ursingii* | Pu-PT4b | 4 | JGKHHJ_0113 | BAC0347\|silR\|sp\|Q9ZHD3\|SILR_SALTM | 92.982 | 228 | 14 | 2 | 1 | 226 | 1 | 228 | 1,07E-136 | 419 | 100 | BAC0347\|silR\|sp\|Q9ZHD3\|SILR_SALTM |
| 17102_plasmid_0 | silS | *Phytobacter ursingii* | Pu-PT4b | 4 | JGKHHJ_0114 | BAC0348\|silS\|sp\|Q9ZHD4\|SILS_SALTM | 91.498 | 494 | 38 | 3 | 1 | 490 | 1 | 494 | 0 | 907 | 99 | BAC0348\|silS\|sp\|Q9ZHD4\|SILS_SALTM |
| 17102_chromosome | acrA | *Phytobacter ursingii* | Pu-PT4b | | IIJIHF_04100 | BAC0005\|acrA\|sp\|P0AE06\|ACRA_ECOLI | 84.962 | 399 | 58 | 1 | 1 | 399 | 1 | 397 | 0 | 650 | 100 | BAC0005\|acrA\|sp\|P0AE06\|ACRA_ECOLI |
| 17102_chromosome | acrB | *Phytobacter ursingii* | Pu-PT4b | | IIJIHF_04099 | BAC0006\|acrB\|sp\|P31224\|ACRB_ECOLI | 89.418 | 1049 | 111 | 0 | 1 | 1049 | 1 | 1049 | 0 | 1913 | 100 | BAC0006\|acrB\|sp\|P31224\|ACRB_ECOLI |
| 17102_chromosome | acrD | *Phytobacter ursingii* | Pu-PT4b | | IIJIHF_03733 | BAC0563\|acrD\|tr\|Q8ZN77\|Q8ZN77_SALTY | 90.531 | 1035 | 98 | 0 | 1 | 1035 | 1 | 1035 | 0 | 1940 | 99 | BAC0563\|acrD\|tr\|Q8ZN77\|Q8ZN77_SALTY |
| 17102_chromosome | actP/yjcG | *Phytobacter ursingii* | Pu-PT4b | | IIJIHF_04410 | BAC0564\|actP/yjcG\|sp\|P32705\|ACTP_ECOL | 91.075 | 549 | 49 | 0 | 1 | 549 | 1 | 549 | 0 | 1011 | 100 | BAC0564\|actP/yjcG\|sp\|P32705\|ACTP_ECOLI |
| 17102_chromosome | baeR | *Phytobacter ursingii* | Pu-PT4b | | IIJIHF_02590 | BAC0039\|baeR\|sp\|P69228\|BAER_ECOLI | 93.333 | 240 | 16 | 0 | 1 | 240 | 1 | 240 | 1,82E-151 | 457 | 100 | BAC0039\|baeR\|sp\|P69228\|BAER_ECOLI |
| 17102_chromosome | bcr | *Phytobacter ursingii* | Pu-PT4b | | IIJIHF_03135 | BAC0041\|bcr\|sp\|P28246\|BCR_ECOLI | 86.364 | 396 | 54 | 0 | 1 | 396 | 1 | 396 | 0 | 663 | 99 | BAC0041\|bcr\|sp\|P28246\|BCR_ECOLI |
| 17102_chromosome | bhsA/ycfR/com | *Phytobacter ursingii* | Pu-PT4b | | IIJIHF_02104 | BAC0049\|bhsA/ycfR/comC\|sp\|P0AB40\|BHSA | 81.176 | 85 | 16 | 0 | 1 | 85 | 1 | 85 | 8.06e-48 | 142 | 100 | BAC0049\|bhsA/ycfR/comC\|sp\|P0AB40\|BHSA_ |
| 17102_chromosome | copA | *Phytobacter ursingii* | Pu-PT4b | | IIJIHF_03908 | BAC0725\|copA\|sp\|Q59385\|COPA_ECOLI | 84.892 | 834 | 125 | 1 | 1 | 833 | 1 | 834 | 0 | 1397 | 100 | BAC0725\|copA\|sp\|Q59385\|COPA_ECOLI |
| 17102_chromosome | corA | *Phytobacter ursingii* | Pu-PT4b | | IIJIHF_02437 | BAC0641\|corA\|sp\|P0A2R8\|CORA_SALTY | 95.253 | 316 | 15 | 0 | 1 | 316 | 1 | 316 | 0 | 616 | 100 | BAC0641\|corA\|sp\|P0A2R8\|CORA_SALTY |
| 17102_chromosome | corC | *Phytobacter ursingii* | Pu-PT4b | | IIJIHF_01118 | BAC0088\|corC\|sp\|P0A2L3\|CORC_SALTY | 94.178 | 292 | 16 | 1 | 1 | 291 | 1 | 292 | 0 | 529 | 100 | BAC0088\|corC\|sp\|P0A2L3\|CORC_SALTY |
| 17102_chromosome | corD | *Phytobacter ursingii* | Pu-PT4b | | IIJIHF_04586 | BAC0644\|corD\|sp\|Q56017\|APAG_SALTY | 85.6 | 125 | 18 | 0 | 1 | 125 | 1 | 125 | 1,25E-61 | 221 | 100 | BAC0644\|corD\|sp\|Q56017\|APAG_SALTY |
| 17102_chromosome | cpxA | *Phytobacter ursingii* | Pu-PT4b | | IIJIHF_01444 | BAC0532\|cpxA\|tr\|C4WZK5\|C4WZK5_KLEPN | 94.092 | 457 | 27 | 0 | 1 | 457 | 1 | 457 | 0 | 817 | 100 | BAC0532\|cpxA\|tr\|C4WZK5\|C4WZK5_KLEPN |
| 17102_chromosome | cpxR | *Phytobacter ursingii* | Pu-PT4b | | IIJIHF_01445 | BAC0533\|cpxR\|tr\|C4WZK6\|C4WZK6_KLEPN | 96.121 | 232 | 9 | 0 | 1 | 232 | 1 | 232 | 4.62e-155 | 425 | 100 | BAC0533\|cpxR\|tr\|C4WZK6\|C4WZK6_KLEPN |
| 17102_chromosome | cueR/ybbI | *Phytobacter ursingii* | Pu-PT4b | | IIJIHF_03909 | BAC0105\|cueR/ybbI\|sp\|P0A9G4\|CUER_EC | 85.075 | 134 | 20 | 0 | 1 | 134 | 1 | 134 | 9,91E-72 | 244 | 96 | BAC0105\|cueR/ybbI\|sp\|P0A9G4\|CUER_ECO |
| 17102_chromosome | cutE/lnt | *Phytobacter ursingii* | Pu-PT4b | | IIJIHF_01117 | BAC0115\|cutE/lnt\|sp\|P23930\|LNT_ECOLI | 83.953 | 511 | 82 | 0 | 1 | 511 | 1 | 511 | 0 | 886 | 99 | BAC0115\|cutE/lnt\|sp\|P23930\|LNT_ECOLI |
| 17102_chromosome | dsbA | *Phytobacter ursingii* | Pu-PT4b | | IIJIHF_01379 | BAC0136\|dsbA\|sp\|P0AEG4\|DSBA_ECOLI | 81.25 | 208 | 38 | 1 | 1 | 207 | 1 | 208 | 5.45e-131 | 362 | 100 | BAC0136\|dsbA\|sp\|P0AEG4\|DSBA_ECOLI |
| 17102_chromosome | dsbB | *Phytobacter ursingii* | Pu-PT4b | | IIJIHF_05179 | BAC0137\|dsbB\|sp\|P0A6M2\|DSBB_ECOLI | 81.818 | 176 | 32 | 0 | 1 | 176 | 1 | 176 | 2.84e-111 | 310 | 100 | BAC0137\|dsbB\|sp\|P0A6M2\|DSBB_ECOLI |
| 17102_chromosome | dsbC | *Phytobacter ursingii* | Pu-PT4b | | IIJIHF_01879 | BAC0138\|dsbC\|sp\|P0AEG6\|DSBC_ECOLI | 81.435 | 237 | 43 | 1 | 1 | 237 | 1 | 236 | 4,50E-134 | 413 | 100 | BAC0138\|dsbC\|sp\|P0AEG6\|DSBC_ECOLI |
| 17102_chromosome | emmdR | *Phytobacter ursingii* | Pu-PT4b | | IIJIHF_05250 | BAC0146\|emmdR\|tr\|D5CJ69\|D5CJ69_ENTC | 89.542 | 459 | 48 | 0 | 1 | 459 | 1 | 459 | 0 | 825 | 99 | BAC0146\|emmdR\|tr\|D5CJ69\|D5CJ69_ENTCC |
| 17102_chromosome | emrA | *Phytobacter ursingii* | Pu-PT4b | | IIJIHF_04698 | BAC0147\|emrA\|sp\|P27303\|EMRA_ECOLI | 83.077 | 390 | 66 | 0 | 1 | 390 | 1 | 390 | 0 | 660 | 100 | BAC0147\|emrA\|sp\|P27303\|EMRA_ECOLI |
| 17102_chromosome | emrB | *Phytobacter ursingii* | Pu-PT4b | | IIJIHF_04697 | BAC0148\|emrB\|sp\|P0AEJ0\|EMRB_ECOLI | 93.426 | 502 | 33 | 0 | 1 | 502 | 1 | 502 | 0 | 937 | 98 | BAC0148\|emrB\|sp\|P0AEJ0\|EMRB_ECOLI |
| 17102_chromosome | emrD | *Phytobacter ursingii* | Pu-PT4b | | IIJIHF_02821 | BAC0149\|emrD\|sp\|P31442\|EMRD_ECOLI | 82.234 | 394 | 69 | 1 | 1 | 394 | 1 | 393 | 0 | 569 | 95 | BAC0149\|emrD\|sp\|P31442\|EMRD_ECOLI |
| 17102_chromosome | emrR | *Phytobacter ursingii* | Pu-PT4b | | IIJIHF_04699 | BAC0559\|emrR\|sp\|P0ACR9\|MPRA_ECOLI | 90.857 | 175 | 16 | 0 | 1 | 175 | 1 | 175 | 4.55e-121 | 334 | 99 | BAC0559\|emrR\|sp\|P0ACR9\|MPRA_ECOLI |
| 17102_chromosome | fabI | *Phytobacter ursingii* | Pu-PT4b | | IIJIHF_00098 | BAC0156\|fabI\|sp\|P0AEK4\|FABI_ECOLI | 93.893 | 262 | 16 | 0 | 1 | 262 | 1 | 262 | 0 | 510 | 100 | BAC0156\|fabI\|sp\|P0AEK4\|FABI_ECOLI |
| 17102_chromosome | fieF/yiip | *Phytobacter ursingii* | Pu-PT4b | | IIJIHF_01447 | BAC0167\|fieF/yiip\|sp\|P69380\|FIEF_ECOLI | 87.671 | 292 | 36 | 0 | 1 | 292 | 1 | 292 | 0 | 516 | 99 | BAC0167\|fieF/yiip\|sp\|P69380\|FIEF_ECOLI |
| 17102_chromosome | glpF | *Phytobacter ursingii* | Pu-PT4b | | IIJIHF_00392 | BAC0181\|glpF\|sp\|P0AER0\|GLPF_ECOLI | 92.308 | 78 | 6 | 0 | 1 | 78 | 1 | 78 | 2,22E-31 | 147 | 96 | BAC0181\|glpF\|sp\|P0AER0\|GLPF_ECOLI |
| 17102_chromosome | glpF | *Phytobacter ursingii* | Pu-PT4b | | IIJIHF_01460 | BAC0181\|glpF\|sp\|P0AER0\|GLPF_ECOLI | 89.362 | 282 | 29 | 1 | 1 | 282 | 1 | 281 | 0 | 515 | 100 | BAC0181\|glpF\|sp\|P0AER0\|GLPF_ECOLI |
| 17102_chromosome | ibpA | *Phytobacter ursingii* | Pu-PT4b | | IIJIHF_04840 | BAC0194\|ibpA\|sp\|P0C054\|IBPA_ECOLI | 94.161 | 137 | 8 | 0 | 1 | 137 | 1 | 137 | 1.9e-95 | 266 | 100 | BAC0194\|ibpA\|sp\|P0C054\|IBPA_ECOLI |
| 17102_chromosome | ibpB | *Phytobacter ursingii* | Pu-PT4b | | IIJIHF_04841 | BAC0195\|ibpB\|sp\|P0C058\|IBPB_ECOLI | 80.986 | 142 | 27 | 0 | 1 | 142 | 1 | 142 | 5,01E-70 | 243 | 100 | BAC0195\|ibpB\|sp\|P0C058\|IBPB_ECOLI |
| 17102_chromosome | iclR | *Phytobacter ursingii* | Pu-PT4b | | IIJIHF_03773 | BAC0196\|iclR\|sp\|P16528\|ICLR_ECOLI | 87.226 | 274 | 35 | 0 | 1 | 274 | 1 | 274 | 0 | 495 | 99 | BAC0196\|iclR\|sp\|P16528\|ICLR_ECOLI |
| 17102_chromosome | kexD | *Phytobacter ursingii* | Pu-PT4b | | IIJIHF_02744 | BAC0492\|kexD\|tr\|A6TA71\|A6TA71_KLEP7 | 86.307 | 1037 | 142 | 0 | 1 | 1037 | 1 | 1037 | 0 | 1838 | 99 | BAC0492\|kexD\|tr\|A6TA71\|A6TA71_KLEP7 |
| 17102_chromosome | kpnE | *Phytobacter ursingii* | Pu-PT4b | | IIJIHF_01259 | BAC0476\|kpnE\|tr\|C4X7Z3\|C4X7Z3_KLEPN | 80 | 120 | 24 | 0 | 1 | 120 | 1 | 120 | 4.06e-64 | 186 | 100 | BAC0476\|kpnE\|tr\|C4X7Z3\|C4X7Z3_KLEPN |
| 17102_chromosome | kpnF | *Phytobacter ursingii* | Pu-PT4b | | IIJIHF_01260 | BAC0477\|kpnF\|tr\|C4X7Z4\|C4X7Z4_KLEPN | 82.569 | 109 | 19 | 0 | 1 | 109 | 1 | 109 | 3.55e-61 | 177 | 100 | BAC0477\|kpnF\|tr\|C4X7Z4\|C4X7Z4_KLEPN |
| 17102_chromosome | kpnO | *Phytobacter ursingii* | Pu-PT4b | | IIJIHF_03152 | BAC0529\|kpnO\|tr\|C4XBC3\|C4XBC3_KLEPN | 81.067 | 375 | 59 | 3 | 1 | 373 | 1 | 365 | 0 | 602 | 100 | BAC0529\|kpnO\|tr\|C4XBC3\|C4XBC3_KLEPN |
| 17102_chromosome | marA | *Phytobacter ursingii* | Pu-PT4b | | IIJIHF_01579 | BAC0560\|marA\|sp\|P0ACH5\|MARA_ECOLI | 92.126 | 127 | 10 | 0 | 1 | 127 | 1 | 127 | 2,63E-71 | 245 | 100 | BAC0560\|marA\|sp\|P0ACH5\|MARA_ECOLI |
| 17102_chromosome | marR | *Phytobacter ursingii* | Pu-PT4b | | IIJIHF_01578 | BAC0561\|marR\|sp\|P27245\|MARR_ECOLI | 87.5 | 144 | 18 | 0 | 11 | 154 | 1 | 144 | 5,68E-79 | 266 | 94 | BAC0561\|marR\|sp\|P27245\|MARR_ECOLI |
| 17102_chromosome | mdfA/cmr | *Phytobacter ursingii* | Pu-PT4b | | IIJIHF_02152 | BAC0208\|mdfA/cmr\|sp\|P0AEY8\|MDFA_ECO | 86.308 | 409 | 56 | 0 | 1 | 409 | 1 | 409 | 0 | 713 | 99 | BAC0208\|mdfA/cmr\|sp\|P0AEY8\|MDFA_ECOL |
| 17102_chromosome | mdtB/yegN | *Phytobacter ursingii* | Pu-PT4b | | IIJIHF_02594 | BAC0211\|mdtB/yegN\|sp\|P76398\|MDTB_EC | 89.904 | 1040 | 105 | 0 | 1 | 1040 | 1 | 1040 | 0 | 1832 | 100 | BAC0211\|mdtB/yegN\|sp\|P76398\|MDTB_ECO |

| | | | | | | | | | | | | | | | | | |
|---|---|---|---|---|---|---|---|---|---|---|---|---|---|---|---|---|---|
| 17102_chromosome | mdtC/yegO | *Phytobacter ursingii* | Pu-PT4b | IIJIHF_02593 | BAC0212\|mdtC/yegO\|sp\|P76399\|MDTC_ECO | 89.951 | 1025 | 103 | 0 | 1 | 1025 | 1 | 1025 | 0 | 1828 | 100 | BAC0212\|mdtC/yegO\|sp\|P76399\|MDTC_ECO |
| 17102_chromosome | mdtG/yceE | *Phytobacter ursingii* | Pu-PT4b | IIJIHF_02042 | BAC0215\|mdtG/yceE\|sp\|P25744\|MDTG_ECO | 84.328 | 402 | 60 | 1 | 2 | 403 | 5 | 403 | 0 | 660 | 98 | BAC0215\|mdtG/yceE\|sp\|P25744\|MDTG_ECO |
| 17102_chromosome | mdtK/ydhE | *Phytobacter ursingii* | Pu-PT4b | IIJIHF_01278 | BAC0218\|mdtK/ydhE\|sp\|P37340\|MDTK_ECO | 88.84 | 457 | 51 | 0 | 1 | 457 | 1 | 457 | 0 | 810 | 100 | BAC0218\|mdtK/ydhE\|sp\|P37340\|MDTK_ECO |
| 17102_chromosome | mgtA | *Phytobacter ursingii* | Pu-PT4b | IIJIHF_03535 | BAC0087\|mgtA\|sp\|P0ABB8\|ATMA_ECOLI | 85.683 | 901 | 126 | 1 | 1 | 901 | 1 | 898 | 0 | 1607 | 100 | BAC0087\|mgtA\|sp\|P0ABB8\|ATMA_ECOLI |
| 17102_chromosome | mntH/yfeP | *Phytobacter ursingii* | Pu-PT4b | IIJIHF_00890 | BAC0251\|mntH/yfeP\|sp\|P0A769\|MNTH_ECO | 89.563 | 412 | 43 | 0 | 1 | 412 | 1 | 412 | 0 | 728 | 100 | BAC0251\|mntH/yfeP\|sp\|P0A769\|MNTH_ECOL |
| 17102_chromosome | mntP/yebN | *Phytobacter ursingii* | Pu-PT4b | IIJIHF_00924 | BAC0252\|mntP/yebN\|sp\|P76264\|MNTP_ECO | 84.409 | 186 | 29 | 0 | 1 | 186 | 1 | 186 | 3,61E-100 | 323 | 99 | BAC0252\|mntP/yebN\|sp\|P76264\|MNTP_ECO |
| 17102_chromosome | mntR | *Phytobacter ursingii* | Pu-PT4b | IIJIHF_03832 | BAC0253\|mntR\|sp\|P0A9F1\|MNTR_ECOLI | 88.235 | 153 | 17 | 1 | 1 | 152 | 1 | 153 | 2.04e-93 | 263 | 97 | BAC0253\|mntR\|sp\|P0A9F1\|MNTR_ECOLI |
| 17102_chromosome | modA | *Phytobacter ursingii* | Pu-PT4b | IIJIHF_03889 | BAC0609\|modA\|sp\|P37329\|MODA_ECOLI | 84.314 | 255 | 40 | 0 | 1 | 255 | 1 | 255 | 2,11E-145 | 443 | 99 | BAC0609\|modA\|sp\|P37329\|MODA_ECOLI |
| 17102_chromosome | modB | *Phytobacter ursingii* | Pu-PT4b | IIJIHF_03888 | BAC0610\|modB\|sp\|P0AF01\|MODB_ECOLI | 92.576 | 229 | 17 | 0 | 1 | 229 | 1 | 229 | 1,09E-125 | 391 | 100 | BAC0610\|modB\|sp\|P0AF01\|MODB_ECOLI |
| 17102_chromosome | modC | *Phytobacter ursingii* | Pu-PT4b | IIJIHF_03887 | BAC0611\|modC\|sp\|P09833\|MODC_ECOLI | 86.648 | 352 | 47 | 0 | 1 | 352 | 1 | 352 | 0 | 590 | 100 | BAC0611\|modC\|sp\|P09833\|MODC_ECOLI |
| 17102_chromosome | ncrA | *Phytobacter ursingii* | Pu-PT4b | IIJIHF_02386 | BAC0698\|ncrA\|tr\|Q1KLR2\|Q1KLR2_SERMA | 82.407 | 432 | 76 | 0 | 1 | 432 | 1 | 432 | 0 | 718 | 100 | BAC0698\|ncrA\|tr\|Q1KLR2\|Q1KLR2_SERMA |
| 17102_chromosome | ncrC | *Phytobacter ursingii* | Pu-PT4b | IIJIHF_02384 | BAC0265\|ncrC\|tr\|D5CKG5\|D5CKG5_ENTCC | 86.649 | 382 | 43 | 2 | 1 | 382 | 1 | 374 | 0 | 683 | 99 | BAC0265\|ncrC\|tr\|D5CKG5\|D5CKG5_ENTCC |
| 17102_chromosome | nfsA | *Phytobacter ursingii* | Pu-PT4b | IIJIHF_02139 | BAC0540\|nfsA\|sp\|P17117\|NFSA_ECOLI | 82.083 | 240 | 43 | 0 | 1 | 240 | 1 | 240 | 1,55E-129 | 402 | 100 | BAC0540\|nfsA\|sp\|P17117\|NFSA_ECOLI |
| 17102_chromosome | nikA | *Phytobacter ursingii* | Pu-PT4b | IIJIHF_01370 | BAC0270\|nikA\|sp\|P33590\|NIKA_ECOLI | 81.071 | 523 | 99 | 0 | 1 | 523 | 2 | 524 | 0 | 896 | 100 | BAC0270\|nikA\|sp\|P33590\|NIKA_ECOLI |
| 17102_chromosome | nikB | *Phytobacter ursingii* | Pu-PT4b | IIJIHF_01369 | BAC0271\|nikB\|sp\|P33591\|NIKB_ECOLI | 83.758 | 314 | 51 | 0 | 1 | 314 | 1 | 314 | 0 | 548 | 100 | BAC0271\|nikB\|sp\|P33591\|NIKB_ECOLI |
| 17102_chromosome | nikC | *Phytobacter ursingii* | Pu-PT4b | IIJIHF_01368 | BAC0272\|nikC\|sp\|P0AFA9\|NIKC_ECOLI | 84.477 | 277 | 43 | 0 | 1 | 277 | 1 | 277 | 2,11E-146 | 447 | 100 | BAC0272\|nikC\|sp\|P0AFA9\|NIKC_ECOLI |
| 17102_chromosome | nikR | *Phytobacter ursingii* | Pu-PT4b | IIJIHF_01365 | BAC0275\|nikR\|sp\|P0A6Z6\|NIKR_ECOLI | 85.606 | 132 | 19 | 0 | 1 | 132 | 1 | 132 | 6.87e-72 | 207 | 89 | BAC0275\|nikR\|sp\|P0A6Z6\|NIKR_ECOLI |
| 17102_chromosome | nirB | *Phytobacter ursingii* | Pu-PT4b | IIJIHF_02385 | BAC0277\|nirB\|tr\|Q6RUG2\|Q6RUG2_KLEOX | 85.393 | 89 | 13 | 0 | 1 | 89 | 1 | 89 | 6,43E-39 | 158 | 100 | BAC0277\|nirB\|tr\|Q6RUG2\|Q6RUG2_KLEOX |
| 17102_chromosome | ostA/lptD | *Phytobacter ursingii* | Pu-PT4b | IIJIHF_04590 | BAC0296\|ostA/lptD\|sp\|P31554\|LPTD_ECOLI | 82.015 | 784 | 137 | 3 | 9 | 788 | 1 | 784 | 0 | 1363 | 99 | BAC0296\|ostA/lptD\|sp\|P31554\|LPTD_ECOLI |
| 17102_chromosome | oxyRkp | *Phytobacter ursingii* | Pu-PT4b | IIJIHF_01491 | BAC0536\|oxyRkp\|tr\|C4WZN6\|C4WZN6_KLE | 97.705 | 305 | 7 | 0 | 1 | 305 | 1 | 305 | 0 | 611 | 100 | BAC0536\|oxyRkp\|tr\|C4WZN6\|C4WZN6_KLEP |
| 17102_chromosome | phoB | *Phytobacter ursingii* | Pu-PT4b | IIJIHF_05003 | BAC0530\|phoB\|tr\|C4X6T6\|C4X6T6_KLEPN | 90.541 | 222 | 21 | 0 | 1 | 222 | 15 | 236 | 3,08E-135 | 415 | 99 | BAC0530\|phoB\|tr\|C4X6T6\|C4X6T6_KLEPN |
| 17102_chromosome | phoR | *Phytobacter ursingii* | Pu-PT4b | IIJIHF_05002 | BAC0531\|phoR\|tr\|C4X6T5\|C4X6T5_KLEPN | 81.172 | 478 | 89 | 1 | 1 | 477 | 5 | 482 | 0 | 823 | 99 | BAC0531\|phoR\|tr\|C4X6T5\|C4X6T5_KLEPN |
| 17102_chromosome | pitA | *Phytobacter ursingii* | Pu-PT4b | IIJIHF_00457 | BAC0312\|pitA\|sp\|P0AFJ7\|PITA_ECOLI | 85.772 | 499 | 70 | 1 | 1 | 498 | 1 | 499 | 0 | 848 | 100 | BAC0312\|pitA\|sp\|P0AFJ7\|PITA_ECOLI |
| 17102_chromosome | pstA | *Phytobacter ursingii* | Pu-PT4b | IIJIHF_04810 | BAC0315\|pstA\|sp\|P07654\|PSTA_ECOLI | 91.186 | 295 | 26 | 0 | 1 | 295 | 1 | 295 | 0 | 541 | 100 | BAC0315\|pstA\|sp\|P07654\|PSTA_ECOLI |
| 17102_chromosome | pstB | *Phytobacter ursingii* | Pu-PT4b | IIJIHF_04811 | BAC0316\|pstB\|sp\|P0AAH0\|PSTB_ECOLI | 97.276 | 257 | 7 | 0 | 1 | 257 | 1 | 257 | 0 | 526 | 100 | BAC0316\|pstB\|sp\|P0AAH0\|PSTB_ECOLI |
| 17102_chromosome | pstC | *Phytobacter ursingii* | Pu-PT4b | IIJIHF_04809 | BAC0317\|pstC\|sp\|P0AGH8\|PSTC_ECOLI | 94.671 | 319 | 17 | 0 | 1 | 319 | 1 | 319 | 0 | 593 | 100 | BAC0317\|pstC\|sp\|P0AGH8\|PSTC_ECOLI |
| 17102_chromosome | pstS | *Phytobacter ursingii* | Pu-PT4b | IIJIHF_04808 | BAC0318\|pstS\|sp\|P0AG82\|PSTS_ECOLI | 87.861 | 346 | 42 | 0 | 1 | 346 | 1 | 346 | 0 | 602 | 100 | BAC0318\|pstS\|sp\|P0AG82\|PSTS_ECOLI |
| 17102_chromosome | rcnR/yohL | *Phytobacter ursingii* | Pu-PT4b | IIJIHF_03441 | BAC0332\|rcnR/yohL\|sp\|P64530\|RCNR_ECO | 87.778 | 90 | 11 | 0 | 1 | 90 | 1 | 90 | 2,35E-39 | 161 | 100 | BAC0332\|rcnR/yohL\|sp\|P64530\|RCNR_ECOL |
| 17102_chromosome | robA | *Phytobacter ursingii* | Pu-PT4b | IIJIHF_04527 | BAC0334\|robA\|sp\|P0ACI0\|ROB_ECOLI | 82.007 | 289 | 52 | 0 | 1 | 289 | 1 | 289 | 0 | 498 | 100 | BAC0334\|robA\|sp\|P0ACI0\|ROB_ECOLI |
| 17102_chromosome | rpoS | *Phytobacter ursingii* | Pu-PT4b | IIJIHF_04271 | BAC0335\|rpoS\|sp\|P35540\|RPOS_SHIFL | 98.788 | 330 | 4 | 0 | 1 | 330 | 1 | 330 | 0 | 652 | 100 | BAC0335\|rpoS\|sp\|P35540\|RPOS_SHIFL |
| 17102_chromosome | smdA | *Phytobacter ursingii* | Pu-PT4b | IIJIHF_04066 | BAC0353\|smdA\|tr\|A7VN01\|A7VN01_SERMA | 81.431 | 587 | 109 | 0 | 1 | 587 | 1 | 587 | 0 | 954 | 100 | BAC0353\|smdA\|tr\|A7VN01\|A7VN01_SERMA |
| 17102_chromosome | sodA | *Phytobacter ursingii* | Pu-PT4b | IIJIHF_01440 | BAC0368\|sodA\|sp\|P00448\|SODM_ECOLI | 97.087 | 206 | 6 | 0 | 1 | 206 | 1 | 206 | 1,32E-136 | 417 | 100 | BAC0368\|sodA\|sp\|P00448\|SODM_ECOLI |
| 17102_chromosome | sodB | *Phytobacter ursingii* | Pu-PT4b | IIJIHF_03012 | BAC0707\|sodB\|sp\|P0AGD3\|SODF_ECOLI | 90.674 | 193 | 18 | 0 | 1 | 193 | 1 | 193 | 4.61e-133 | 366 | 100 | BAC0707\|sodB\|sp\|P0AGD3\|SODF_ECOLI |
| 17102_chromosome | soxR | *Phytobacter ursingii* | Pu-PT4b | IIJIHF_04401 | BAC0370\|soxR\|sp\|P0ACS2\|SOXR_ECOLI | 90.132 | 152 | 15 | 0 | 1 | 152 | 1 | 152 | 3.24e-102 | 285 | 100 | BAC0370\|soxR\|sp\|P0ACS2\|SOXR_ECOLI |
| 17102_chromosome | soxS | *Phytobacter ursingii* | Pu-PT4b | IIJIHF_04400 | BAC0371\|soxS\|sp\|P0A9E2\|SOXS_ECOLI | 90.476 | 105 | 10 | 0 | 1 | 105 | 1 | 105 | 4.9e-69 | 197 | 98 | BAC0371\|soxS\|sp\|P0A9E2\|SOXS_ECOLI |
| 17102_chromosome | sugE | *Phytobacter ursingii* | Pu-PT4b | IIJIHF_03802 | BAC0378\|sugE\|sp\|P69937\|SUGE_ECOLI | 87.5 | 104 | 13 | 0 | 1 | 104 | 1 | 104 | 2.53e-59 | 172 | 99 | BAC0378\|sugE\|sp\|P69937\|SUGE_ECOLI |
| 17102_chromosome | tolC | *Phytobacter ursingii* | Pu-PT4b | IIJIHF_02273 | BAC0393\|tolC\|sp\|P02930\|TOLC_ECOLI | 86.777 | 484 | 60 | 2 | 1 | 480 | 1 | 484 | 0 | 823 | 99 | BAC0393\|tolC\|sp\|P02930\|TOLC_ECOLI |
| 17102_chromosome | ychH | *Phytobacter ursingii* | Pu-PT4b | IIJIHF_02678 | BAC0434\|ychH\|sp\|P0AB49\|YCHH_ECOLI | 86.957 | 92 | 11 | 1 | 1 | 91 | 1 | 92 | 1,89E-30 | 139 | 100 | BAC0434\|ychH\|sp\|P0AB49\|YCHH_ECOLI |
| 17102_chromosome | yieF | *Phytobacter ursingii* | Pu-PT4b | IIJIHF_04817 | BAC0541\|yieF\|sp\|P0AGE6\|YIEF_ECOLI | 83.422 | 187 | 31 | 0 | 1 | 187 | 1 | 187 | 8,88E-103 | 327 | 99 | BAC0541\|yieF\|sp\|P0AGE6\|YIEF_ECOLI |
| 17102_chromosome | zntR/yhdM | *Phytobacter ursingii* | Pu-PT4b | IIJIHF_01539 | BAC0462\|zntR/yhdM\|sp\|P0ACS5\|ZNTR_ECO | 86.429 | 140 | 19 | 0 | 1 | 140 | 1 | 140 | 8.27e-91 | 255 | 99 | BAC0462\|zntR/yhdM\|sp\|P0ACS5\|ZNTR_ECO |
| 17102_chromosome | znuB/yebI | *Phytobacter ursingii* | Pu-PT4b | IIJIHF_04306 | BAC0464\|znuB/yebI\|sp\|P39832\|ZNUB_ECOL | 92.337 | 261 | 20 | 0 | 1 | 261 | 1 | 261 | 7,69E-158 | 475 | 100 | BAC0464\|znuB/yebI\|sp\|P39832\|ZNUB_ECOL |
| 17102_chromosome | znuC/yebM | *Phytobacter ursingii* | Pu-PT4b | IIJIHF_04307 | BAC0465\|znuC/yebM\|sp\|P0A9X1\|ZNUC_EC | 88 | 250 | 30 | 0 | 1 | 250 | 1 | 250 | 6,78E-149 | 449 | 99 | BAC0465\|znuC/yebM\|sp\|P0A9X1\|ZNUC_ECO |
| 17102_chromosome | zraR/hydH | *Phytobacter ursingii* | Pu-PT4b | IIJIHF_00796 | BAC0467\|zraR/hydH\|sp\|P14375\|ZRAR_ECO | 82.432 | 444 | 74 | 2 | 1 | 443 | 1 | 441 | 0 | 736 | 100 | BAC0467\|zraR/hydH\|sp\|P14375\|ZRAR_ECOL |
| 17102_chromosome | zupT/ygiE | *Phytobacter ursingii* | Pu-PT4b | IIJIHF_02269 | BAC0469\|zupT/ygiE\|sp\|P0A8H3\|ZUPT_ECO | 88.803 | 259 | 27 | 1 | 1 | 259 | 1 | 257 | 1,59E-140 | 431 | 100 | BAC0469\|zupT/ygiE\|sp\|P0A8H3\|ZUPT_ECOL |
| 17102_chromosome | zur/yjbK | *Phytobacter ursingii* | Pu-PT4b | IIJIHF_04383 | BAC0470\|zur/yjbK\|sp\|P0AC51\|ZUR_ECOLI | 88.304 | 171 | 20 | 0 | 1 | 171 | 1 | 171 | 1.9e-114 | 317 | 100 | BAC0470\|zur/yjbK\|sp\|P0AC51\|ZUR_ECOLI |
| 17108_chromosome | acrA | *Phytobacter ursingii* | Pu-PT4b | JGLFDN_04676 | BAC0005\|acrA\|sp\|P0AE06\|ACRA_ECOLI | 84.962 | 399 | 58 | 1 | 1 | 399 | 1 | 397 | 0 | 650 | 100 | BAC0005\|acrA\|sp\|P0AE06\|ACRA_ECOLI |
| 17108_chromosome | acrB | *Phytobacter ursingii* | Pu-PT4b | JGLFDN_04677 | BAC0006\|acrB\|sp\|P31224\|ACRB_ECOLI | 89.418 | 1049 | 111 | 0 | 1 | 1049 | 1 | 1049 | 0 | 1913 | 100 | BAC0006\|acrB\|sp\|P31224\|ACRB_ECOLI |
| 17108_chromosome | acrD | *Phytobacter ursingii* | Pu-PT4b | JGLFDN_01822 | BAC0563\|acrD\|tr\|Q8ZN77\|Q8ZN77_SALTY | 90.531 | 1035 | 98 | 0 | 1 | 1035 | 1 | 1035 | 0 | 1940 | 99 | BAC0563\|acrD\|tr\|Q8ZN77\|Q8ZN77_SALTY |
| 17108_chromosome | actP/yjcG | *Phytobacter ursingii* | Pu-PT4b | JGLFDN_05467 | BAC0564\|actP/yjcG\|sp\|P32705\|ACTP_ECOL | 91.075 | 549 | 49 | 0 | 1 | 549 | 1 | 549 | 0 | 1011 | 100 | BAC0564\|actP/yjcG\|sp\|P32705\|ACTP_ECOLI |
| 17108_chromosome | arsA | *Phytobacter ursingii* | Pu-PT4b | JGLFDN_03101 | BAC0030\|arsA\|sp\|P52145\|ARSA2_ECOLX | 99.142 | 583 | 5 | 0 | 1 | 583 | 1 | 583 | 0 | 1181 | 100 | BAC0030\|arsA\|sp\|P52145\|ARSA2_ECOLX |
| 17108_chromosome | arsA | *Phytobacter ursingii* | Pu-PT4b | JGLFDN_03466 | BAC0030\|arsA\|sp\|P52145\|ARSA2_ECOLX | 99.142 | 583 | 5 | 0 | 1 | 583 | 1 | 583 | 0 | 1181 | 100 | BAC0030\|arsA\|sp\|P52145\|ARSA2_ECOLX |
| 17108_chromosome | arsB | *Phytobacter ursingii* | Pu-PT4b | JGLFDN_03102 | BAC0576\|arsB\|sp\|P52146\|ARSB2_ECOLX | 99.534 | 429 | 2 | 0 | 1 | 429 | 1 | 429 | 0 | 822 | 100 | BAC0576\|arsB\|sp\|P52146\|ARSB2_ECOLX |
| 17108_chromosome | arsB | *Phytobacter ursingii* | Pu-PT4b | JGLFDN_03465 | BAC0576\|arsB\|sp\|P52146\|ARSB2_ECOLX | 99.534 | 429 | 2 | 0 | 1 | 429 | 1 | 429 | 0 | 822 | 100 | BAC0576\|arsB\|sp\|P52146\|ARSB2_ECOLX |
| 17108_chromosome | arsC | *Phytobacter ursingii* | Pu-PT4b | JGLFDN_03103 | BAC0583\|arsC\|sp\|P52147\|ARSC2_ECOLX | 99.291 | 141 | 1 | 0 | 1 | 141 | 1 | 141 | 1.43e-102 | 285 | 100 | BAC0583\|arsC\|sp\|P52147\|ARSC2_ECOLX |
| 17108_chromosome | arsC | *Phytobacter ursingii* | Pu-PT4b | JGLFDN_03464 | BAC0583\|arsC\|sp\|P52147\|ARSC2_ECOLX | 99.291 | 141 | 1 | 0 | 1 | 141 | 1 | 141 | 1.43e-102 | 285 | 100 | BAC0583\|arsC\|sp\|P52147\|ARSC2_ECOLX |
| 17108_chromosome | arsD | *Phytobacter ursingii* | Pu-PT4b | JGLFDN_03100 | BAC0587\|arsD\|sp\|P52148\|ARSD2_ECOLX | 98.333 | 120 | 2 | 0 | 1 | 120 | 1 | 120 | 1,76E-71 | 245 | 100 | BAC0587\|arsD\|sp\|P52148\|ARSD2_ECOLX |
| 17108_chromosome | arsD | *Phytobacter ursingii* | Pu-PT4b | JGLFDN_03467 | BAC0587\|arsD\|sp\|P52148\|ARSD2_ECOLX | 98.333 | 120 | 2 | 0 | 1 | 120 | 1 | 120 | 1,76E-71 | 245 | 100 | BAC0587\|arsD\|sp\|P52148\|ARSD2_ECOLX |
| 17108_chromosome | arsR | *Phytobacter ursingii* | Pu-PT4b | JGLFDN_03099 | BAC0591\|arsR\|sp\|P52144\|ARSR2_ECOLX | 100 | 117 | 0 | 0 | 1 | 117 | 1 | 117 | 2.09e-84 | 237 | 100 | BAC0591\|arsR\|sp\|P52144\|ARSR2_ECOLX |
| 17108_chromosome | arsR | *Phytobacter ursingii* | Pu-PT4b | JGLFDN_03468 | BAC0591\|arsR\|sp\|P52144\|ARSR2_ECOLX | 100 | 117 | 0 | 0 | 1 | 117 | 1 | 117 | 2.09e-84 | 237 | 100 | BAC0591\|arsR\|sp\|P52144\|ARSR2_ECOLX |
| 17108_chromosome | baeR | *Phytobacter ursingii* | Pu-PT4b | JGLFDN_02121 | BAC0039\|baeR\|sp\|P69228\|BAER_ECOLI | 93.333 | 240 | 16 | 0 | 1 | 240 | 1 | 240 | 1,82E-151 | 457 | 100 | BAC0039\|baeR\|sp\|P69228\|BAER_ECOLI |
| 17108_chromosome | bcr | *Phytobacter ursingii* | Pu-PT4b | JGLFDN_02031 | BAC0041\|bcr\|sp\|P28246\|BCR_ECOLI | 86.364 | 396 | 54 | 0 | 1 | 396 | 1 | 396 | 0 | 663 | 99 | BAC0041\|bcr\|sp\|P28246\|BCR_ECOLI |
| 17108_chromosome | bhsA/ycfR/com | *Phytobacter ursingii* | Pu-PT4b | JGLFDN_02539 | BAC0049\|bhsA/ycfR/comC\|sp\|P0AB40\|BHSA | 81.176 | 85 | 16 | 0 | 1 | 85 | 1 | 85 | 8.06e-48 | 142 | 100 | BAC0049\|bhsA/ycfR/comC\|sp\|P0AB40\|BHSA_ |
| 17108_chromosome | copA | *Phytobacter ursingii* | Pu-PT4b | JGLFDN_04654 | BAC0725\|copA\|sp\|Q59385\|COPA_ECOLI | 84.892 | 834 | 125 | 1 | 1 | 833 | 1 | 834 | 0 | 1397 | 100 | BAC0725\|copA\|sp\|Q59385\|COPA_ECOLI |
| 17108_chromosome | corA | *Phytobacter ursingii* | Pu-PT4b | JGLFDN_00702 | BAC0641\|corA\|sp\|P0A2R8\|CORA_SALTY | 95.253 | 316 | 15 | 0 | 1 | 316 | 1 | 316 | 0 | 616 | 100 | BAC0641\|corA\|sp\|P0A2R8\|CORA_SALTY |
| 17108_chromosome | corC | *Phytobacter ursingii* | Pu-PT4b | JGLFDN_04339 | BAC0088\|corC\|sp\|P0A2L3\|CORC_SALTY | 94.178 | 292 | 16 | 1 | 1 | 291 | 1 | 292 | 0 | 529 | 100 | BAC0088\|corC\|sp\|P0A2L3\|CORC_SALTY |
| 17108_chromosome | corD | *Phytobacter ursingii* | Pu-PT4b | JGLFDN_05105 | BAC0644\|corD\|sp\|Q56017\|APAG_SALTY | 85.6 | 125 | 18 | 0 | 1 | 125 | 1 | 125 | 1,25E-61 | 221 | 100 | BAC0644\|corD\|sp\|Q56017\|APAG_SALTY |
| 17108_chromosome | cpxA | *Phytobacter ursingii* | Pu-PT4b | JGLFDN_00585 | BAC0532\|cpxA\|tr\|C4WZK5\|C4WZK5_KLEPN | 94.092 | 457 | 27 | 0 | 1 | 457 | 1 | 457 | 0 | 817 | 100 | BAC0532\|cpxA\|tr\|C4WZK5\|C4WZK5_KLEPN |
| 17108_chromosome | cpxR | *Phytobacter ursingii* | Pu-PT4b | JGLFDN_00586 | BAC0533\|cpxR\|tr\|C4WZK6\|C4WZK6_KLEPN | 96.121 | 232 | 9 | 0 | 1 | 232 | 1 | 232 | 4.62e-155 | 425 | 100 | BAC0533\|cpxR\|tr\|C4WZK6\|C4WZK6_KLEPN |
| 17108_chromosome | cueR/ybbI | *Phytobacter ursingii* | Pu-PT4b | JGLFDN_04653 | BAC0105\|cueR/ybbI\|sp\|P0A9G4\|CUER_ECO | 85.075 | 134 | 20 | 0 | 1 | 134 | 1 | 134 | 9,91E-72 | 244 | 96 | BAC0105\|cueR/ybbI\|sp\|P0A9G4\|CUER_ECOL |
| 17108_chromosome | cutE/lnt | *Phytobacter ursingii* | Pu-PT4b | JGLFDN_04340 | BAC0115\|cutE/lnt\|sp\|P23930\|LNT_ECOLI | 83.953 | 511 | 82 | 0 | 1 | 511 | 1 | 511 | 0 | 886 | 99 | BAC0115\|cutE/lnt\|sp\|P23930\|LNT_ECOLI |
| 17108_chromosome | dsbA | *Phytobacter ursingii* | Pu-PT4b | JGLFDN_00520 | BAC0136\|dsbA\|sp\|P0AEG4\|DSBA_ECOLI | 81.25 | 208 | 38 | 1 | 1 | 207 | 1 | 208 | 5.45e-131 | 362 | 100 | BAC0136\|dsbA\|sp\|P0AEG4\|DSBA_ECOLI |
| 17108_chromosome | dsbB | *Phytobacter ursingii* | Pu-PT4b | JGLFDN_03648 | BAC0137\|dsbB\|sp\|P0A6M2\|DSBB_ECOLI | 81.818 | 176 | 32 | 0 | 1 | 176 | 1 | 176 | 2.84e-111 | 310 | 100 | BAC0137\|dsbB\|sp\|P0A6M2\|DSBB_ECOLI |
| 17108_chromosome | dsbC | *Phytobacter ursingii* | Pu-PT4b | JGLFDN_01353 | BAC0138\|dsbC\|sp\|P0AEG6\|DSBC_ECOLI | 81.435 | 237 | 43 | 1 | 1 | 237 | 1 | 236 | 4,50E-134 | 413 | 100 | BAC0138\|dsbC\|sp\|P0AEG6\|DSBC_ECOLI |
| 17108_chromosome | emmdR | *Phytobacter ursingii* | Pu-PT4b | JGLFDN_02344 | BAC0146\|emmdR\|tr\|D5CJ69\|D5CJ69_ENTC | 89.542 | 459 | 48 | 0 | 1 | 459 | 1 | 459 | 0 | 825 | 99 | BAC0146\|emmdR\|tr\|D5CJ69\|D5CJ69_ENTCC |
| 17108_chromosome | emrA | *Phytobacter ursingii* | Pu-PT4b | JGLFDN_01577 | BAC0147\|emrA\|sp\|P27303\|EMRA_ECOLI | 83.077 | 390 | 66 | 0 | 1 | 390 | 1 | 390 | 0 | 660 | 100 | BAC0147\|emrA\|sp\|P27303\|EMRA_ECOLI |
| 17108_chromosome | emrB | *Phytobacter ursingii* | Pu-PT4b | JGLFDN_01576 | BAC0148\|emrB\|sp\|P0AEJ0\|EMRB_ECOLI | 93.426 | 502 | 33 | 0 | 1 | 502 | 1 | 502 | 0 | 937 | 98 | BAC0148\|emrB\|sp\|P0AEJ0\|EMRB_ECOLI |
| 17108_chromosome | emrD | *Phytobacter ursingii* | Pu-PT4b | JGLFDN_00031 | BAC0149\|emrD\|sp\|P31442\|EMRD_ECOLI | 82.234 | 394 | 69 | 1 | 1 | 394 | 1 | 393 | 0 | 569 | 95 | BAC0149\|emrD\|sp\|P31442\|EMRD_ECOLI |
| 17108_chromosome | emrR | *Phytobacter ursingii* | Pu-PT4b | JGLFDN_01578 | BAC0559\|emrR\|sp\|P0ACR9\|MPRA_ECOLI | 90.857 | 175 | 16 | 0 | 1 | 175 | 1 | 175 | 4.55e-121 | 334 | 99 | BAC0559\|emrR\|sp\|P0ACR9\|MPRA_ECOLI |
| 17108_chromosome | fabI | *Phytobacter ursingii* | Pu-PT4b | JGLFDN_03183 | BAC0156\|fabI\|sp\|P0AEK4\|FABI_ECOLI | 93.893 | 262 | 16 | 0 | 1 | 262 | 1 | 262 | 0 | 510 | 100 | BAC0156\|fabI\|sp\|P0AEK4\|FABI_ECOLI |
| 17108_chromosome | fieF/yiip | *Phytobacter ursingii* | Pu-PT4b | JGLFDN_00588 | BAC0167\|fieF/yiip\|sp\|P69380\|FIEF_ECOLI | 87.671 | 292 | 36 | 0 | 1 | 292 | 1 | 292 | 0 | 516 | 99 | BAC0167\|fieF/yiip\|sp\|P69380\|FIEF_ECOLI |
| 17108_chromosome | glpF | *Phytobacter ursingii* | Pu-PT4b | JGLFDN_00601 | BAC0181\|glpF\|sp\|P0AER0\|GLPF_ECOLI | 89.362 | 282 | 29 | 1 | 1 | 282 | 1 | 281 | 0 | 515 | 100 | BAC0181\|glpF\|sp\|P0AER0\|GLPF_ECOLI |
| 17108_chromosome | glpF | *Phytobacter ursingii* | Pu-PT4b | JGLFDN_01200 | BAC0181\|glpF\|sp\|P0AER0\|GLPF_ECOLI | 92.308 | 78 | 6 | 0 | 1 | 78 | 1 | 78 | 2,22E-31 | 147 | 96 | BAC0181\|glpF\|sp\|P0AER0\|GLPF_ECOLI |
| 17108_chromosome | ibpA | *Phytobacter ursingii* | Pu-PT4b | JGLFDN_00018 | BAC0194\|ibpA\|sp\|P0C054\|IBPA_ECOLI | 94.161 | 137 | 8 | 0 | 1 | 137 | 1 | 137 | 1.9e-95 | 266 | 100 | BAC0194\|ibpA\|sp\|P0C054\|IBPA_ECOLI |
| 17108_chromosome | ibpB | *Phytobacter ursingii* | Pu-PT4b | JGLFDN_00019 | BAC0195\|ibpB\|sp\|P0C058\|IBPB_ECOLI | 80.986 | 142 | 27 | 0 | 1 | 142 | 1 | 142 | 5,01E-70 | 243 | 100 | BAC0195\|ibpB\|sp\|P0C058\|IBPB_ECOLI |
| 17108_chromosome | iclR | *Phytobacter ursingii* | Pu-PT4b | JGLFDN_05544 | BAC0196\|iclR\|sp\|P16528\|ICLR_ECOLI | 87.226 | 274 | 35 | 0 | 1 | 274 | 1 | 274 | 0 | 495 | 99 | BAC0196\|iclR\|sp\|P16528\|ICLR_ECOLI |
| 17108_chromosome | kexD | *Phytobacter ursingii* | Pu-PT4b | JGLFDN_02867 | BAC0492\|kexD\|tr\|A6TA71\|A6TA71_KLEP7 | 86.307 | 1037 | 142 | 0 | 1 | 1037 | 1 | 1037 | 0 | 1838 | 99 | BAC0492\|kexD\|tr\|A6TA71\|A6TA71_KLEP7 |
| 17108_chromosome | kpnE | *Phytobacter ursingii* | Pu-PT4b | JGLFDN_02990 | BAC0476\|kpnE\|tr\|C4X7Z3\|C4X7Z3_KLEPN | 80 | 120 | 24 | 0 | 1 | 120 | 1 | 120 | 4.06e-64 | 186 | 100 | BAC0476\|kpnE\|tr\|C4X7Z3\|C4X7Z3_KLEPN |
| 17108_chromosome | kpnF | *Phytobacter ursingii* | Pu-PT4b | JGLFDN_02991 | BAC0477\|kpnF\|tr\|C4X7Z4\|C4X7Z4_KLEPN | 82.569 | 109 | 19 | 0 | 1 | 109 | 1 | 109 | 3.55e-61 | 177 | 100 | BAC0477\|kpnF\|tr\|C4X7Z4\|C4X7Z4_KLEPN |
| 17108_chromosome | kpnO | *Phytobacter ursingii* | Pu-PT4b | JGLFDN_02014 | BAC0529\|kpnO\|tr\|C4XBC3\|C4XBC3_KLEPN | 81.067 | 375 | 59 | 3 | 1 | 373 | 1 | 365 | 0 | 602 | 100 | BAC0529\|kpnO\|tr\|C4XBC3\|C4XBC3_KLEPN |
| 17108_chromosome | marA | *Phytobacter ursingii* | Pu-PT4b | JGLFDN_03072 | BAC0560\|marA\|sp\|P0ACH5\|MARA_ECOLI | 92.126 | 127 | 10 | 0 | 1 | 127 | 1 | 127 | 2,63E-71 | 245 | 100 | BAC0560\|marA\|sp\|P0ACH5\|MARA_ECOLI |
| 17108_chromosome | marR | *Phytobacter ursingii* | Pu-PT4b | JGLFDN_03073 | BAC0561\|marR\|sp\|P27245\|MARR_ECOLI | 87.5 | 144 | 18 | 0 | 11 | 154 | 1 | 144 | 5,68E-79 | 266 | 94 | BAC0561\|marR\|sp\|P27245\|MARR_ECOLI |

| | | | | | | | | | | | | | | | | | | |
|---|---|---|---|---|---|---|---|---|---|---|---|---|---|---|---|---|---|---|
| 17108_chromosome | mdfA/cmr | *Phytobacter ursingii* | Pu-PT4b | | JGLFDN_04149 | BAC0208\|mdfA/cmr\|sp\|P0AEY8\|MDFA_ECO | 86.308 | 409 | 56 | 0 | 1 | 409 | 1 | 409 | 0 | 713 | 99 | BAC0208\|mdfA/cmr\|sp\|P0AEY8\|MDFA_ECOL |
| 17108_chromosome | mdtB/yegN | *Phytobacter ursingii* | Pu-PT4b | | JGLFDN_02125 | BAC0211\|mdtB/yegN\|sp\|P76398\|MDTB_ECO | 89.904 | 1040 | 105 | 0 | 1 | 1040 | 1 | 1040 | 0 | 1832 | 100 | BAC0211\|mdtB/yegN\|sp\|P76398\|MDTB_ECO |
| 17108_chromosome | mdtC/yegO | *Phytobacter ursingii* | Pu-PT4b | | JGLFDN_02124 | BAC0212\|mdtC/yegO\|sp\|P76399\|MDTC_EC | 89.951 | 1025 | 103 | 0 | 1 | 1025 | 1 | 1025 | 0 | 1828 | 100 | BAC0212\|mdtC/yegO\|sp\|P76399\|MDTC_ECO |
| 17108_chromosome | mdtG/yceE | *Phytobacter ursingii* | Pu-PT4b | | JGLFDN_02477 | BAC0215\|mdtG/yceE\|sp\|P25744\|MDTG_EC | 84.328 | 402 | 60 | 1 | 2 | 403 | 5 | 403 | 0 | 660 | 98 | BAC0215\|mdtG/yceE\|sp\|P25744\|MDTG_ECO |
| 17108_chromosome | mdtK/ydhE | *Phytobacter ursingii* | Pu-PT4b | | JGLFDN_02770 | BAC0218\|mdtK/ydhE\|sp\|P37340\|MDTK_EC | 88.84 | 457 | 51 | 0 | 1 | 457 | 1 | 457 | 0 | 810 | 100 | BAC0218\|mdtK/ydhE\|sp\|P37340\|MDTK_ECO |
| 17108_chromosome | mgtA | *Phytobacter ursingii* | Pu-PT4b | | JGLFDN_05304 | BAC0087\|mgtA\|sp\|P0ABB8\|ATMA_ECOLI | 85.683 | 901 | 126 | 1 | 1 | 901 | 1 | 898 | 0 | 1607 | 100 | BAC0087\|mgtA\|sp\|P0ABB8\|ATMA_ECOLI |
| 17108_chromosome | mntH/yfeP | *Phytobacter ursingii* | Pu-PT4b | | JGLFDN_01865 | BAC0251\|mntH/yfeP\|sp\|P0A769\|MNTH_EC | 89.563 | 412 | 43 | 0 | 1 | 412 | 1 | 412 | 0 | 728 | 100 | BAC0251\|mntH/yfeP\|sp\|P0A769\|MNTH_ECO |
| 17108_chromosome | mntP/yebN | *Phytobacter ursingii* | Pu-PT4b | | JGLFDN_03749 | BAC0252\|mntP/yebN\|sp\|P76264\|MNTP_EC | 84.409 | 186 | 29 | 0 | 1 | 186 | 1 | 186 | 3,61E-100 | 323 | 99 | BAC0252\|mntP/yebN\|sp\|P76264\|MNTP_ECO |
| 17108_chromosome | mntR | *Phytobacter ursingii* | Pu-PT4b | | JGLFDN_04195 | BAC0253\|mntR\|sp\|P0A9F1\|MNTR_ECOLI | 88.235 | 153 | 17 | 1 | 1 | 152 | 1 | 153 | 2.04e-93 | 263 | 97 | BAC0253\|mntR\|sp\|P0A9F1\|MNTR_ECOLI |
| 17108_chromosome | modA | *Phytobacter ursingii* | Pu-PT4b | | JGLFDN_04252 | BAC0609\|modA\|sp\|P37329\|MODA_ECOLI | 84.314 | 255 | 40 | 0 | 1 | 255 | 1 | 255 | 2,11E-145 | 443 | 99 | BAC0609\|modA\|sp\|P37329\|MODA_ECOLI |
| 17108_chromosome | modB | *Phytobacter ursingii* | Pu-PT4b | | JGLFDN_04251 | BAC0610\|modB\|sp\|P0AF01\|MODB_ECOLI | 92.576 | 229 | 17 | 0 | 1 | 229 | 1 | 229 | 1,09E-125 | 391 | 100 | BAC0610\|modB\|sp\|P0AF01\|MODB_ECOLI |
| 17108_chromosome | modC | *Phytobacter ursingii* | Pu-PT4b | | JGLFDN_04250 | BAC0611\|modC\|sp\|P09833\|MODC_ECOLI | 86.648 | 352 | 47 | 0 | 1 | 352 | 1 | 352 | 0 | 590 | 100 | BAC0611\|modC\|sp\|P09833\|MODC_ECOLI |
| 17108_chromosome | ncrA | *Phytobacter ursingii* | Pu-PT4b | | JGLFDN_01069 | BAC0698\|ncrA\|tr\|Q1KLR2\|Q1KLR2_SERMA | 82.407 | 432 | 76 | 0 | 1 | 432 | 1 | 432 | 0 | 718 | 100 | BAC0698\|ncrA\|tr\|Q1KLR2\|Q1KLR2_SERMA |
| 17108_chromosome | ncrC | *Phytobacter ursingii* | Pu-PT4b | | JGLFDN_01071 | BAC0265\|ncrC\|tr\|D5CKG5\|D5CKG5_ENTCC | 86.649 | 382 | 43 | 2 | 1 | 382 | 1 | 374 | 0 | 683 | 99 | BAC0265\|ncrC\|tr\|D5CKG5\|D5CKG5_ENTCC |
| 17108_chromosome | nfsA | *Phytobacter ursingii* | Pu-PT4b | | JGLFDN_04136 | BAC0540\|nfsA\|sp\|P17117\|NFSA_ECOLI | 82.083 | 240 | 43 | 0 | 1 | 240 | 1 | 240 | 1,55E-129 | 402 | 100 | BAC0540\|nfsA\|sp\|P17117\|NFSA_ECOLI |
| 17108_chromosome | nikA | *Phytobacter ursingii* | Pu-PT4b | | JGLFDN_00331 | BAC0270\|nikA\|sp\|P33590\|NIKA_ECOLI | 81.071 | 523 | 99 | 0 | 1 | 523 | 2 | 524 | 0 | 896 | 100 | BAC0270\|nikA\|sp\|P33590\|NIKA_ECOLI |
| 17108_chromosome | nikB | *Phytobacter ursingii* | Pu-PT4b | | JGLFDN_00330 | BAC0271\|nikB\|sp\|P33591\|NIKB_ECOLI | 83.758 | 314 | 51 | 0 | 1 | 314 | 1 | 314 | 0 | 548 | 100 | BAC0271\|nikB\|sp\|P33591\|NIKB_ECOLI |
| 17108_chromosome | nikC | *Phytobacter ursingii* | Pu-PT4b | | JGLFDN_00329 | BAC0272\|nikC\|sp\|P0AFA9\|NIKC_ECOLI | 84.477 | 277 | 43 | 0 | 1 | 277 | 1 | 277 | 2,11E-146 | 447 | 100 | BAC0272\|nikC\|sp\|P0AFA9\|NIKC_ECOLI |
| 17108_chromosome | nikR | *Phytobacter ursingii* | Pu-PT4b | | JGLFDN_00326 | BAC0275\|nikR\|sp\|P0A6Z6\|NIKR_ECOLI | 85.606 | 132 | 19 | 0 | 1 | 132 | 1 | 132 | 6.87e-72 | 207 | 89 | BAC0275\|nikR\|sp\|P0A6Z6\|NIKR_ECOLI |
| 17108_chromosome | nirB | *Phytobacter ursingii* | Pu-PT4b | | JGLFDN_01070 | BAC0277\|nirB\|tr\|Q6RUG2\|Q6RUG2_KLEOX | 85.393 | 89 | 13 | 0 | 1 | 89 | 1 | 89 | 6,43E-39 | 158 | 100 | BAC0277\|nirB\|tr\|Q6RUG2\|Q6RUG2_KLEOX |
| 17108_chromosome | ostA/lptD | *Phytobacter ursingii* | Pu-PT4b | | JGLFDN_05101 | BAC0296\|ostA/lptD\|sp\|P31554\|LPTD_ECOL | 82.015 | 784 | 137 | 3 | 9 | 788 | 1 | 784 | 0 | 1363 | 99 | BAC0296\|ostA/lptD\|sp\|P31554\|LPTD_ECOLI |
| 17108_chromosome | oxyRkp | *Phytobacter ursingii* | Pu-PT4b | | JGLFDN_00632 | BAC0536\|oxyRkp\|tr\|C4WZN6\|C4WZN6_KLE | 97.705 | 305 | 7 | 0 | 1 | 305 | 1 | 305 | 0 | 611 | 100 | BAC0536\|oxyRkp\|tr\|C4WZN6\|C4WZN6_KLEP |
| 17108_chromosome | phoB | *Phytobacter ursingii* | Pu-PT4b | | JGLFDN_02614 | BAC0530\|phoB\|tr\|C4X6T6\|C4X6T6_KLEPN | 90.541 | 222 | 21 | 0 | 1 | 222 | 15 | 236 | 3,08E-135 | 415 | 99 | BAC0530\|phoB\|tr\|C4X6T6\|C4X6T6_KLEPN |
| 17108_chromosome | phoR | *Phytobacter ursingii* | Pu-PT4b | | JGLFDN_02613 | BAC0531\|phoR\|tr\|C4X6T5\|C4X6T5_KLEPN | 81.172 | 478 | 89 | 1 | 1 | 477 | 5 | 482 | 0 | 823 | 99 | BAC0531\|phoR\|tr\|C4X6T5\|C4X6T5_KLEPN |
| 17108_chromosome | pitA | *Phytobacter ursingii* | Pu-PT4b | | JGLFDN_00297 | BAC0312\|pitA\|sp\|P0AFJ7\|PITA_ECOLI | 85.772 | 499 | 70 | 1 | 1 | 498 | 1 | 499 | 0 | 848 | 100 | BAC0312\|pitA\|sp\|P0AFJ7\|PITA_ECOLI |
| 17108_chromosome | pstA | *Phytobacter ursingii* | Pu-PT4b | | JGLFDN_05589 | BAC0315\|pstA\|sp\|P07654\|PSTA_ECOLI | 91.186 | 295 | 26 | 0 | 1 | 295 | 1 | 295 | 0 | 541 | 100 | BAC0315\|pstA\|sp\|P07654\|PSTA_ECOLI |
| 17108_chromosome | pstB | *Phytobacter ursingii* | Pu-PT4b | | JGLFDN_05590 | BAC0316\|pstB\|sp\|P0AAH0\|PSTB_ECOLI | 97.276 | 257 | 7 | 0 | 1 | 257 | 1 | 257 | 0 | 526 | 100 | BAC0316\|pstB\|sp\|P0AAH0\|PSTB_ECOLI |
| 17108_chromosome | pstC | *Phytobacter ursingii* | Pu-PT4b | | JGLFDN_05588 | BAC0317\|pstC\|sp\|P0AGH8\|PSTC_ECOLI | 94.671 | 319 | 17 | 0 | 1 | 319 | 1 | 319 | 0 | 593 | 100 | BAC0317\|pstC\|sp\|P0AGH8\|PSTC_ECOLI |
| 17108_chromosome | pstS | *Phytobacter ursingii* | Pu-PT4b | | JGLFDN_05587 | BAC0318\|pstS\|sp\|P0AG82\|PSTS_ECOLI | 87.861 | 346 | 42 | 0 | 1 | 346 | 1 | 346 | 0 | 602 | 100 | BAC0318\|pstS\|sp\|P0AG82\|PSTS_ECOLI |
| 17108_chromosome | rcnR/yohL | *Phytobacter ursingii* | Pu-PT4b | | JGLFDN_01708 | BAC0332\|rcnR/yohL\|sp\|P64530\|RCNR_ECO | 87.778 | 90 | 11 | 0 | 1 | 90 | 1 | 90 | 2,35E-39 | 161 | 100 | BAC0332\|rcnR/yohL\|sp\|P64530\|RCNR_ECOL |
| 17108_chromosome | robA | *Phytobacter ursingii* | Pu-PT4b | | JGLFDN_05164 | BAC0334\|robA\|sp\|P0ACI0\|ROB_ECOLI | 82.007 | 289 | 52 | 0 | 1 | 289 | 1 | 289 | 0 | 498 | 100 | BAC0334\|robA\|sp\|P0ACI0\|ROB_ECOLI |
| 17108_chromosome | rpoS | *Phytobacter ursingii* | Pu-PT4b | | JGLFDN_01493 | BAC0335\|rpoS\|sp\|P35540\|RPOS_SHIFL | 98.788 | 330 | 4 | 0 | 1 | 330 | 1 | 330 | 0 | 652 | 100 | BAC0335\|rpoS\|sp\|P35540\|RPOS_SHIFL |
| 17108_chromosome | smdA | *Phytobacter ursingii* | Pu-PT4b | | JGLFDN_04710 | BAC0353\|smdA\|tr\|A7VN01\|A7VN01_SERMA | 81.431 | 587 | 109 | 0 | 1 | 587 | 1 | 587 | 0 | 954 | 100 | BAC0353\|smdA\|tr\|A7VN01\|A7VN01_SERMA |
| 17108_chromosome | sodA | *Phytobacter ursingii* | Pu-PT4b | | JGLFDN_00581 | BAC0368\|sodA\|sp\|P00448\|SODM_ECOLI | 97.087 | 206 | 6 | 0 | 1 | 206 | 1 | 206 | 1,32E-136 | 417 | 100 | BAC0368\|sodA\|sp\|P00448\|SODM_ECOLI |
| 17108_chromosome | sodB | *Phytobacter ursingii* | Pu-PT4b | | JGLFDN_02782 | BAC0707\|sodB\|sp\|P0AGD3\|SODF_ECOLI | 90.674 | 193 | 18 | 0 | 1 | 193 | 1 | 193 | 4.61e-133 | 366 | 100 | BAC0707\|sodB\|sp\|P0AGD3\|SODF_ECOLI |
| 17108_chromosome | soxR | *Phytobacter ursingii* | Pu-PT4b | | JGLFDN_05476 | BAC0370\|soxR\|sp\|P0ACS2\|SOXR_ECOLI | 90.132 | 152 | 15 | 0 | 1 | 152 | 1 | 152 | 3.24e-102 | 285 | 100 | BAC0370\|soxR\|sp\|P0ACS2\|SOXR_ECOLI |
| 17108_chromosome | soxS | *Phytobacter ursingii* | Pu-PT4b | | JGLFDN_05477 | BAC0371\|soxS\|sp\|P0A9E2\|SOXS_ECOLI | 90.476 | 105 | 10 | 0 | 1 | 105 | 1 | 105 | 4.9e-69 | 197 | 98 | BAC0371\|soxS\|sp\|P0A9E2\|SOXS_ECOLI |
| 17108_chromosome | sugE | *Phytobacter ursingii* | Pu-PT4b | | JGLFDN_05419 | BAC0378\|sugE\|sp\|P69937\|SUGE_ECOLI | 87.5 | 104 | 13 | 0 | 1 | 104 | 1 | 104 | 2.53e-59 | 172 | 99 | BAC0378\|sugE\|sp\|P69937\|SUGE_ECOLI |
| 17108_chromosome | tolC | *Phytobacter ursingii* | Pu-PT4b | | JGLFDN_01118 | BAC0393\|tolC\|sp\|P02930\|TOLC_ECOLI | 86.777 | 484 | 60 | 2 | 1 | 480 | 1 | 484 | 0 | 823 | 99 | BAC0393\|tolC\|sp\|P02930\|TOLC_ECOLI |
| 17108_chromosome | ychH | *Phytobacter ursingii* | Pu-PT4b | | JGLFDN_03497 | BAC0434\|ychH\|sp\|P0AB49\|YCHH_ECOLI | 86.957 | 92 | 11 | 1 | 1 | 91 | 1 | 92 | 1,89E-30 | 139 | 100 | BAC0434\|ychH\|sp\|P0AB49\|YCHH_ECOLI |
| 17108_chromosome | yieF | *Phytobacter ursingii* | Pu-PT4b | | JGLFDN_05596 | BAC0541\|yieF\|sp\|P0AGE6\|YIEF_ECOLI | 83.422 | 187 | 31 | 0 | 1 | 187 | 1 | 187 | 8,88E-103 | 327 | 99 | BAC0541\|yieF\|sp\|P0AGE6\|YIEF_ECOLI |
| 17108_chromosome | zntR/yhdM | *Phytobacter ursingii* | Pu-PT4b | | JGLFDN_00785 | BAC0462\|zntR/yhdM\|sp\|P0ACS5\|ZNTR_EC | 86.429 | 140 | 19 | 0 | 1 | 140 | 1 | 140 | 8.27e-91 | 255 | 99 | BAC0462\|zntR/yhdM\|sp\|P0ACS5\|ZNTR_ECO |
| 17108_chromosome | znuB/yebI | *Phytobacter ursingii* | Pu-PT4b | | JGLFDN_03793 | BAC0464\|znuB/yebI\|sp\|P39832\|ZNUB_ECO | 92.337 | 261 | 20 | 0 | 1 | 261 | 1 | 261 | 7,69E-158 | 475 | 100 | BAC0464\|znuB/yebI\|sp\|P39832\|ZNUB_ECOL |
| 17108_chromosome | znuC/yebM | *Phytobacter ursingii* | Pu-PT4b | | JGLFDN_03792 | BAC0465\|znuC/yebM\|sp\|P0A9X1\|ZNUC_EC | 88 | 250 | 30 | 0 | 1 | 250 | 1 | 250 | 6,78E-149 | 449 | 99 | BAC0465\|znuC/yebM\|sp\|P0A9X1\|ZNUC_ECO |
| 17108_chromosome | zraR/hydH | *Phytobacter ursingii* | Pu-PT4b | | JGLFDN_00508 | BAC0467\|zraR/hydH\|sp\|P14375\|ZRAR_ECO | 82.432 | 444 | 74 | 2 | 1 | 443 | 1 | 441 | 0 | 736 | 100 | BAC0467\|zraR/hydH\|sp\|P14375\|ZRAR_ECOL |
| 17108_chromosome | zupT/ygiE | *Phytobacter ursingii* | Pu-PT4b | | JGLFDN_01114 | BAC0469\|zupT/ygiE\|sp\|P0A8H3\|ZUPT_ECO | 88.803 | 259 | 27 | 1 | 1 | 259 | 1 | 257 | 1,59E-140 | 431 | 100 | BAC0469\|zupT/ygiE\|sp\|P0A8H3\|ZUPT_ECOL |
| 17108_chromosome | zur/yjbK | *Phytobacter ursingii* | Pu-PT4b | | JGLFDN_05494 | BAC0470\|zur/yjbK\|sp\|P0AC51\|ZUR_ECOLI | 88.304 | 171 | 20 | 0 | 1 | 171 | 1 | 171 | 1.9e-114 | 317 | 100 | BAC0470\|zur/yjbK\|sp\|P0AC51\|ZUR_ECOLI |
| 17108_plasmid_1 | arsA | *Phytobacter ursingii* | Pu-PT4b | 4 | PMDKFK_0212 | BAC0030\|arsA\|sp\|P52145\|ARSA2_ECOLX | 99.142 | 583 | 5 | 0 | 1 | 583 | 1 | 583 | 0 | 1181 | 100 | BAC0030\|arsA\|sp\|P52145\|ARSA2_ECOLX |
| 17108_plasmid_1 | arsB | *Phytobacter ursingii* | Pu-PT4b | 4 | PMDKFK_0213 | BAC0576\|arsB\|sp\|P52146\|ARSB2_ECOLX | 99.534 | 429 | 2 | 0 | 1 | 429 | 1 | 429 | 0 | 822 | 100 | BAC0576\|arsB\|sp\|P52146\|ARSB2_ECOLX |
| 17108_plasmid_1 | arsC | *Phytobacter ursingii* | Pu-PT4b | 4 | PMDKFK_0214 | BAC0583\|arsC\|sp\|P52147\|ARSC2_ECOLX | 99.291 | 141 | 1 | 0 | 1 | 141 | 1 | 141 | 1.43e-102 | 285 | 100 | BAC0583\|arsC\|sp\|P52147\|ARSC2_ECOLX |
| 17108_plasmid_1 | arsD | *Phytobacter ursingii* | Pu-PT4b | 4 | PMDKFK_0211 | BAC0587\|arsD\|sp\|P52148\|ARSD2_ECOLX | 98.333 | 120 | 2 | 0 | 1 | 120 | 1 | 120 | 1,76E-71 | 245 | 100 | BAC0587\|arsD\|sp\|P52148\|ARSD2_ECOLX |
| 17108_plasmid_1 | arsR | *Phytobacter ursingii* | Pu-PT4b | 4 | PMDKFK_0210 | BAC0591\|arsR\|sp\|P52144\|ARSR2_ECOLX | 100 | 117 | 0 | 0 | 1 | 117 | 1 | 117 | 2.09e-84 | 237 | 100 | BAC0591\|arsR\|sp\|P52144\|ARSR2_ECOLX |
| 17108_plasmid_1 | merA | *Phytobacter ursingii* | Pu-PT4b | 4 | PMDKFK_0051 | sp\|P94702\|MERA_ENTAG | 99.643 | 561 | 2 | 0 | 1 | 561 | 1 | 561 | 0 | 1133 | 100 | sp\|P94702\|MERA_ENTAG |
| 17108_plasmid_1 | merA | *Phytobacter ursingii* | Pu-PT4b | 4 | PMDKFK_0193 | sp\|P94702\|MERA_ENTAG | 99.643 | 561 | 2 | 0 | 1 | 561 | 1 | 561 | 0 | 1133 | 100 | sp\|P94702\|MERA_ENTAG |
| 17108_plasmid_1 | merC | *Phytobacter ursingii* | Pu-PT4b | 4 | PMDKFK_0050 | BAC0664\|merC\|tr\|O66048\|O66048_PSEST | 80.142 | 141 | 28 | 0 | 1 | 141 | 1 | 141 | 2,01E-63 | 226 | 100 | BAC0664\|merC\|tr\|O66048\|O66048_PSEST |
| 17108_plasmid_1 | merC | *Phytobacter ursingii* | Pu-PT4b | 4 | PMDKFK_0192 | BAC0664\|merC\|tr\|O66048\|O66048_PSEST | 80.142 | 141 | 28 | 0 | 1 | 141 | 1 | 141 | 2,01E-63 | 226 | 100 | BAC0664\|merC\|tr\|O66048\|O66048_PSEST |
| 17108_plasmid_1 | merD | *Phytobacter ursingii* | Pu-PT4b | 4 | PMDKFK_0052 | sp\|P0A2Q7\|MERD_ENTAG | 100 | 121 | 0 | 0 | 1 | 121 | 1 | 121 | 1.72e-83 | 235 | 100 | sp\|P0A2Q7\|MERD_ENTAG |
| 17108_plasmid_1 | merD | *Phytobacter ursingii* | Pu-PT4b | 4 | PMDKFK_0194 | sp\|P0A2Q7\|MERD_ENTAG | 100 | 121 | 0 | 0 | 1 | 121 | 1 | 121 | 1.72e-83 | 235 | 100 | sp\|P0A2Q7\|MERD_ENTAG |
| 17108_plasmid_1 | merE | *Phytobacter ursingii* | Pu-PT4b | 4 | PMDKFK_0053 | BAC0672\|merE\|tr\|Q79BE4\|Q79BE4_PSEST | 96.154 | 78 | 3 | 0 | 1 | 78 | 1 | 78 | 2,00E-51 | 150 | 100 | BAC0672\|merE\|tr\|Q79BE4\|Q79BE4_PSEST |
| 17108_plasmid_1 | merE | *Phytobacter ursingii* | Pu-PT4b | 4 | PMDKFK_0195 | BAC0672\|merE\|tr\|Q79BE4\|Q79BE4_PSEST | 96.154 | 78 | 3 | 0 | 1 | 78 | 1 | 78 | 2,00E-51 | 150 | 100 | BAC0672\|merE\|tr\|Q79BE4\|Q79BE4_PSEST |
| 17108_plasmid_1 | merP | *Phytobacter ursingii* | Pu-PT4b | 4 | PMDKFK_0049 | sp\|P0A218\|MERP_ENTCL | 100 | 91 | 0 | 0 | 1 | 91 | 1 | 91 | 9,90E-49 | 182 | 100 | sp\|P0A218\|MERP_ENTCL |
| 17108_plasmid_1 | merP | *Phytobacter ursingii* | Pu-PT4b | 4 | PMDKFK_0191 | sp\|P0A218\|MERP_ENTCL | 100 | 91 | 0 | 0 | 1 | 91 | 1 | 91 | 9,90E-49 | 182 | 100 | sp\|P0A218\|MERP_ENTCL |
| 17108_plasmid_1 | merR | *Phytobacter ursingii* | Pu-PT4b | 4 | PMDKFK_0047 | BAC0689\|merR\|tr\|Q934S8\|Q934S8_THIFE | 88.742 | 151 | 17 | 0 | 1 | 151 | 1 | 151 | 1.76e-98 | 275 | 100 | BAC0689\|merR\|tr\|Q934S8\|Q934S8_THIFE |
| 17108_plasmid_1 | merR | *Phytobacter ursingii* | Pu-PT4b | 4 | PMDKFK_0189 | BAC0689\|merR\|tr\|Q934S8\|Q934S8_THIFE | 88.742 | 151 | 17 | 0 | 1 | 151 | 1 | 151 | 1.76e-98 | 275 | 100 | BAC0689\|merR\|tr\|Q934S8\|Q934S8_THIFE |
| 17108_plasmid_1 | merT | *Phytobacter ursingii* | Pu-PT4b | 4 | PMDKFK_0048 | sp\|P94700\|MERT_ENTAG | 100 | 120 | 0 | 0 | 2 | 121 | 7 | 126 | 2.75e-84 | 237 | 99 | sp\|P94700\|MERT_ENTAG |
| 17108_plasmid_1 | merT | *Phytobacter ursingii* | Pu-PT4b | 4 | PMDKFK_0190 | sp\|P94700\|MERT_ENTAG | 100 | 120 | 0 | 0 | 2 | 121 | 7 | 126 | 2.75e-84 | 237 | 99 | sp\|P94700\|MERT_ENTAG |
| 17108_plasmid_1 | pcoA | *Phytobacter ursingii* | Pu-PT4b | 4 | PMDKFK_0115 | BAC0303\|pcoA\|sp\|Q47452\|PCOA_ECOLX | 100 | 605 | 0 | 0 | 1 | 605 | 1 | 605 | 0 | 1255 | 100 | BAC0303\|pcoA\|sp\|Q47452\|PCOA_ECOLX |
| 17108_plasmid_1 | pcoB | *Phytobacter ursingii* | Pu-PT4b | 4 | PMDKFK_0114 | BAC0304\|pcoB\|sp\|Q47453\|PCOB_ECOLX | 99.662 | 296 | 1 | 0 | 1 | 296 | 1 | 296 | 0 | 607 | 100 | BAC0304\|pcoB\|sp\|Q47453\|PCOB_ECOLX |
| 17108_plasmid_1 | pcoC | *Phytobacter ursingii* | Pu-PT4b | 4 | PMDKFK_0113 | BAC0305\|pcoC\|sp\|Q47454\|PCOC_ECOLX | 100 | 126 | 0 | 0 | 1 | 126 | 1 | 126 | 1,04E-75 | 256 | 100 | BAC0305\|pcoC\|sp\|Q47454\|PCOC_ECOLX |
| 17108_plasmid_1 | pcoD | *Phytobacter ursingii* | Pu-PT4b | 4 | PMDKFK_0112 | BAC0306\|pcoD\|sp\|Q47455\|PCOD_ECOLX | 100 | 309 | 0 | 0 | 1 | 309 | 1 | 309 | 0 | 612 | 100 | BAC0306\|pcoD\|sp\|Q47455\|PCOD_ECOLX |
| 17108_plasmid_1 | pcoE | *Phytobacter ursingii* | Pu-PT4b | 4 | PMDKFK_0109 | BAC0307\|pcoE\|sp\|Q47459\|PCOE_ECOLX | 90.972 | 144 | 13 | 0 | 1 | 144 | 1 | 144 | 1.94e-83 | 237 | 100 | BAC0307\|pcoE\|sp\|Q47459\|PCOE_ECOLX |
| 17108_plasmid_1 | pcoR | *Phytobacter ursingii* | Pu-PT4b | 4 | PMDKFK_0111 | BAC0308\|pcoR\|sp\|Q47456\|PCOR_ECOLX | 100 | 226 | 0 | 0 | 1 | 226 | 1 | 226 | 6,75E-153 | 457 | 100 | BAC0308\|pcoR\|sp\|Q47456\|PCOR_ECOLX |
| 17108_plasmid_1 | pcoS | *Phytobacter ursingii* | Pu-PT4b | 4 | PMDKFK_0110 | BAC0309\|pcoS\|sp\|Q47457\|PCOS_ECOLX | 98.712 | 466 | 6 | 0 | 1 | 466 | 1 | 466 | 0 | 945 | 100 | BAC0309\|pcoS\|sp\|Q47457\|PCOS_ECOLX |
| 17108_plasmid_1 | qacEdelta1 | *Phytobacter ursingii* | Pu-PT4b | 4 | PMDKFK_0025 | BAC0323\|qacEdelta1\|tr\|Q7BQY4\|Q7BQY4_P | 100 | 115 | 0 | 0 | 1 | 115 | 1 | 115 | 2,07E-61 | 219 | 100 | BAC0323\|qacEdelta1\|tr\|Q7BQY4\|Q7BQY4_PS |
| 17108_plasmid_1 | silA | *Phytobacter ursingii* | Pu-PT4b | 4 | PMDKFK_0122 | BAC0341\|silA\|sp\|Q9ZHC9\|SILA_SALTM | 99.141 | 1048 | 9 | 0 | 1 | 1048 | 1 | 1048 | 0 | 2103 | 100 | BAC0341\|silA\|sp\|Q9ZHC9\|SILA_SALTM |
| 17108_plasmid_1 | silB | *Phytobacter ursingii* | Pu-PT4b | 4 | PMDKFK_0123 | BAC0342\|silB\|sp\|Q9ZHD0\|SILB_SALTM | 96.047 | 430 | 17 | 0 | 1 | 430 | 1 | 430 | 0 | 857 | 100 | BAC0342\|silB\|sp\|Q9ZHD0\|SILB_SALTM |
| 17108_plasmid_1 | silC | *Phytobacter ursingii* | Pu-PT4b | 4 | PMDKFK_0125 | BAC0343\|silC\|sp\|Q9ZHD2\|SILC_SALTM | 96.746 | 461 | 15 | 0 | 1 | 461 | 1 | 461 | 0 | 908 | 100 | BAC0343\|silC\|sp\|Q9ZHD2\|SILC_SALTM |
| 17108_plasmid_1 | silE | *Phytobacter ursingii* | Pu-PT4b | 4 | PMDKFK_0128 | BAC0344\|silE\|sp\|Q9Z4N3\|SILE_SALTM | 86.014 | 143 | 20 | 0 | 1 | 143 | 1 | 143 | 3,92E-72 | 248 | 100 | BAC0344\|silE\|sp\|Q9Z4N3\|SILE_SALTM |
| 17108_plasmid_1 | silF | *Phytobacter ursingii* | Pu-PT4b | 4 | PMDKFK_0124 | tr\|R4WBT7\|R4WBT7_KLEPN | 97.436 | 117 | 3 | 0 | 1 | 117 | 1 | 117 | 1.37e-82 | 232 | 100 | tr\|R4WBT7\|R4WBT7_KLEPN |
| 17108_plasmid_1 | silP | *Phytobacter ursingii* | Pu-PT4b | 4 | PMDKFK_0120 | BAC0346\|silP\|sp\|Q9ZHC7\|SILP_SALTM | 98.403 | 814 | 12 | 1 | 1 | 813 | 11 | 824 | 0 | 1629 | 100 | BAC0346\|silP\|sp\|Q9ZHC7\|SILP_SALTM |
| 17108_plasmid_1 | silR | *Phytobacter ursingii* | Pu-PT4b | 4 | PMDKFK_0126 | BAC0347\|silR\|sp\|Q9ZHD3\|SILR_SALTM | 92.982 | 228 | 14 | 2 | 1 | 226 | 1 | 228 | 1,07E-136 | 419 | 100 | BAC0347\|silR\|sp\|Q9ZHD3\|SILR_SALTM |
| 17108_plasmid_1 | silS | *Phytobacter ursingii* | Pu-PT4b | 4 | PMDKFK_0127 | BAC0348\|silS\|sp\|Q9ZHD4\|SILS_SALTM | 91.498 | 494 | 38 | 3 | 1 | 490 | 1 | 494 | 0 | 907 | 99 | BAC0348\|silS\|sp\|Q9ZHD4\|SILS_SALTM |
| 17110_chromosome | acrA | *Phytobacter ursingii* | Pu-PT4d | | HEBHLD_01631 | BAC0005\|acrA\|sp\|P0AE06\|ACRA_ECOLI | 84.962 | 399 | 58 | 1 | 1 | 399 | 1 | 397 | 0 | 650 | 100 | BAC0005\|acrA\|sp\|P0AE06\|ACRA_ECOLI |
| 17110_chromosome | acrB | *Phytobacter ursingii* | Pu-PT4d | | HEBHLD_01630 | BAC0006\|acrB\|sp\|P31224\|ACRB_ECOLI | 89.418 | 1049 | 111 | 0 | 1 | 1049 | 1 | 1049 | 0 | 1913 | 100 | BAC0006\|acrB\|sp\|P31224\|ACRB_ECOLI |
| 17110_chromosome | acrD | *Phytobacter ursingii* | Pu-PT4d | | HEBHLD_04490 | BAC0563\|acrD\|tr\|Q8ZN77\|Q8ZN77_SALTY | 90.531 | 1035 | 98 | 0 | 1 | 1035 | 1 | 1035 | 0 | 1940 | 99 | BAC0563\|acrD\|tr\|Q8ZN77\|Q8ZN77_SALTY |
| 17110_chromosome | actP/yjcG | *Phytobacter ursingii* | Pu-PT4d | | HEBHLD_00838 | BAC0564\|actP/yjcG\|sp\|P32705\|ACTP_ECOL | 91.075 | 549 | 49 | 0 | 1 | 549 | 1 | 549 | 0 | 1011 | 100 | BAC0564\|actP/yjcG\|sp\|P32705\|ACTP_ECOLI |
| 17110_chromosome | arsA | *Phytobacter ursingii* | Pu-PT4d | | HEBHLD_02842 | BAC0030\|arsA\|sp\|P52145\|ARSA2_ECOLX | 99.142 | 583 | 5 | 0 | 1 | 583 | 1 | 583 | 0 | 1181 | 100 | BAC0030\|arsA\|sp\|P52145\|ARSA2_ECOLX |
| 17110_chromosome | arsA | *Phytobacter ursingii* | Pu-PT4d | | HEBHLD_03207 | BAC0030\|arsA\|sp\|P52145\|ARSA2_ECOLX | 99.142 | 583 | 5 | 0 | 1 | 583 | 1 | 583 | 0 | 1181 | 100 | BAC0030\|arsA\|sp\|P52145\|ARSA2_ECOLX |
| 17110_chromosome | arsB | *Phytobacter ursingii* | Pu-PT4d | | HEBHLD_02843 | BAC0576\|arsB\|sp\|P52146\|ARSB2_ECOLX | 99.534 | 429 | 2 | 0 | 1 | 429 | 1 | 429 | 0 | 822 | 100 | BAC0576\|arsB\|sp\|P52146\|ARSB2_ECOLX |
| 17110_chromosome | arsB | *Phytobacter ursingii* | Pu-PT4d | | HEBHLD_03206 | BAC0576\|arsB\|sp\|P52146\|ARSB2_ECOLX | 99.534 | 429 | 2 | 0 | 1 | 429 | 1 | 429 | 0 | 822 | 100 | BAC0576\|arsB\|sp\|P52146\|ARSB2_ECOLX |
| 17110_chromosome | arsC | *Phytobacter ursingii* | Pu-PT4d | | HEBHLD_02844 | BAC0583\|arsC\|sp\|P52147\|ARSC2_ECOLX | 99.291 | 141 | 1 | 0 | 1 | 141 | 1 | 141 | 1.43e-102 | 285 | 100 | BAC0583\|arsC\|sp\|P52147\|ARSC2_ECOLX |

| | | | | | | | | | | | | | | | | | |
|---|---|---|---|---|---|---|---|---|---|---|---|---|---|---|---|---|---|
| 17110_chromosome | arsC | *Phytobacter ursingii* | Pu-PT4d | | HEBHLD_03205 | BAC0583\|arsC\|sp\|P52147\|ARSC2_ECOLX | 98.582 | 141 | 2 | 0 | 1 | 141 | 1 | 141 | 6.49e-102 | 283 | 100 | BAC0583\|arsC\|sp\|P52147\|ARSC2_ECOLX |
| 17110_chromosome | arsD | *Phytobacter ursingii* | Pu-PT4d | | HEBHLD_02841 | BAC0587\|arsD\|sp\|P52148\|ARSD2_ECOLX | 98.333 | 120 | 2 | 0 | 1 | 120 | 1 | 120 | 1,76E-71 | 245 | 100 | BAC0587\|arsD\|sp\|P52148\|ARSD2_ECOLX |
| 17110_chromosome | arsD | *Phytobacter ursingii* | Pu-PT4d | | HEBHLD_03208 | BAC0587\|arsD\|sp\|P52148\|ARSD2_ECOLX | 98.333 | 120 | 2 | 0 | 1 | 120 | 1 | 120 | 1,76E-71 | 245 | 100 | BAC0587\|arsD\|sp\|P52148\|ARSD2_ECOLX |
| 17110_chromosome | arsR | *Phytobacter ursingii* | Pu-PT4d | | HEBHLD_02840 | BAC0591\|arsR\|sp\|P52144\|ARSR2_ECOLX | 100 | 117 | 0 | 0 | 1 | 117 | 1 | 117 | 2.09e-84 | 237 | 100 | BAC0591\|arsR\|sp\|P52144\|ARSR2_ECOLX |
| 17110_chromosome | arsR | *Phytobacter ursingii* | Pu-PT4d | | HEBHLD_03209 | BAC0591\|arsR\|sp\|P52144\|ARSR2_ECOLX | 100 | 117 | 0 | 0 | 1 | 117 | 1 | 117 | 2.09e-84 | 237 | 100 | BAC0591\|arsR\|sp\|P52144\|ARSR2_ECOLX |
| 17110_chromosome | baeR | *Phytobacter ursingii* | Pu-PT4d | | HEBHLD_04191 | BAC0039\|baeR\|sp\|P69228\|BAER_ECOLI | 93.333 | 240 | 16 | 0 | 1 | 240 | 1 | 240 | 1,82E-151 | 457 | 100 | BAC0039\|baeR\|sp\|P69228\|BAER_ECOLI |
| 17110_chromosome | bcr | *Phytobacter ursingii* | Pu-PT4d | | HEBHLD_04281 | BAC0041\|bcr\|sp\|P28246\|BCR_ECOLI | 86.364 | 396 | 54 | 0 | 1 | 396 | 1 | 396 | 0 | 663 | 99 | BAC0041\|bcr\|sp\|P28246\|BCR_ECOLI |
| 17110_chromosome | bhsA/ycfR/com | *Phytobacter ursingii* | Pu-PT4d | | HEBHLD_03772 | BAC0049\|bhsA/ycfR/comC\|sp\|P0AB40\|BHSA | 81.176 | 85 | 16 | 0 | 1 | 85 | 1 | 85 | 8.06e-48 | 142 | 100 | BAC0049\|bhsA/ycfR/comC\|sp\|P0AB40\|BHSA_ |
| 17110_chromosome | copA | *Phytobacter ursingii* | Pu-PT4d | | HEBHLD_01653 | BAC0725\|copA\|sp\|Q59385\|COPA_ECOLI | 84.892 | 834 | 125 | 1 | 1 | 833 | 1 | 834 | 0 | 1397 | 100 | BAC0725\|copA\|sp\|Q59385\|COPA_ECOLI |
| 17110_chromosome | corC | *Phytobacter ursingii* | Pu-PT4d | | HEBHLD_01970 | BAC0088\|corC\|sp\|P0A2L3\|CORC_SALTY | 94.178 | 292 | 16 | 1 | 1 | 291 | 1 | 292 | 0 | 529 | 100 | BAC0088\|corC\|sp\|P0A2L3\|CORC_SALTY |
| 17110_chromosome | corD | *Phytobacter ursingii* | Pu-PT4d | | HEBHLD_01201 | BAC0644\|corD\|sp\|Q56017\|APAG_SALTY | 85.6 | 125 | 18 | 0 | 1 | 125 | 1 | 125 | 1,25E-61 | 221 | 100 | BAC0644\|corD\|sp\|Q56017\|APAG_SALTY |
| 17110_chromosome | cpxA | *Phytobacter ursingii* | Pu-PT4d | | HEBHLD_00117 | BAC0532\|cpxA\|tr\|C4WZK5\|C4WZK5_KLEPN | 94.092 | 457 | 27 | 0 | 1 | 457 | 1 | 457 | 0 | 817 | 100 | BAC0532\|cpxA\|tr\|C4WZK5\|C4WZK5_KLEPN |
| 17110_chromosome | cpxR | *Phytobacter ursingii* | Pu-PT4d | | HEBHLD_00116 | BAC0533\|cpxR\|tr\|C4WZK6\|C4WZK6_KLEPN | 96.121 | 232 | 9 | 0 | 1 | 232 | 1 | 232 | 4.62e-155 | 425 | 100 | BAC0533\|cpxR\|tr\|C4WZK6\|C4WZK6_KLEPN |
| 17110_chromosome | cueR/ybbI | *Phytobacter ursingii* | Pu-PT4d | | HEBHLD_01654 | BAC0105\|cueR/ybbI\|sp\|P0A9G4\|CUER_ECO | 85.075 | 134 | 20 | 0 | 1 | 134 | 1 | 134 | 9,91E-72 | 244 | 96 | BAC0105\|cueR/ybbI\|sp\|P0A9G4\|CUER_ECOL |
| 17110_chromosome | cutE/lnt | *Phytobacter ursingii* | Pu-PT4d | | HEBHLD_01969 | BAC0115\|cutE/lnt\|sp\|P23930\|LNT_ECOLI | 83.953 | 511 | 82 | 0 | 1 | 511 | 1 | 511 | 0 | 886 | 99 | BAC0115\|cutE/lnt\|sp\|P23930\|LNT_ECOLI |
| 17110_chromosome | dsbA | *Phytobacter ursingii* | Pu-PT4d | | HEBHLD_00182 | BAC0136\|dsbA\|sp\|P0AEG4\|DSBA_ECOLI | 81.25 | 208 | 38 | 1 | 1 | 207 | 1 | 208 | 5.45e-131 | 362 | 100 | BAC0136\|dsbA\|sp\|P0AEG4\|DSBA_ECOLI |
| 17110_chromosome | dsbB | *Phytobacter ursingii* | Pu-PT4d | | HEBHLD_02660 | BAC0137\|dsbB\|sp\|P0A6M2\|DSBB_ECOLI | 81.818 | 176 | 32 | 0 | 1 | 176 | 1 | 176 | 2.84e-111 | 310 | 100 | BAC0137\|dsbB\|sp\|P0A6M2\|DSBB_ECOLI |
| 17110_chromosome | dsbC | *Phytobacter ursingii* | Pu-PT4d | | HEBHLD_04959 | BAC0138\|dsbC\|sp\|P0AEG6\|DSBC_ECOLI | 81.435 | 237 | 43 | 1 | 1 | 237 | 1 | 236 | 4,50E-134 | 413 | 100 | BAC0138\|dsbC\|sp\|P0AEG6\|DSBC_ECOLI |
| 17110_chromosome | emmdR | *Phytobacter ursingii* | Pu-PT4d | | HEBHLD_03967 | BAC0146\|emmdR\|tr\|D5CJ69\|D5CJ69_ENTC | 89.542 | 459 | 48 | 0 | 1 | 459 | 1 | 459 | 0 | 825 | 99 | BAC0146\|emmdR\|tr\|D5CJ69\|D5CJ69_ENTCC |
| 17110_chromosome | emrA | *Phytobacter ursingii* | Pu-PT4d | | HEBHLD_04735 | BAC0147\|emrA\|sp\|P27303\|EMRA_ECOLI | 83.077 | 390 | 66 | 0 | 1 | 390 | 1 | 390 | 0 | 660 | 100 | BAC0147\|emrA\|sp\|P27303\|EMRA_ECOLI |
| 17110_chromosome | emrB | *Phytobacter ursingii* | Pu-PT4d | | HEBHLD_04736 | BAC0148\|emrB\|sp\|P0AEJ0\|EMRB_ECOLI | 93.426 | 502 | 33 | 0 | 1 | 502 | 1 | 502 | 0 | 937 | 98 | BAC0148\|emrB\|sp\|P0AEJ0\|EMRB_ECOLI |
| 17110_chromosome | emrD | *Phytobacter ursingii* | Pu-PT4d | | HEBHLD_00672 | BAC0149\|emrD\|sp\|P31442\|EMRD_ECOLI | 82.234 | 394 | 69 | 1 | 1 | 394 | 1 | 393 | 0 | 569 | 95 | BAC0149\|emrD\|sp\|P31442\|EMRD_ECOLI |
| 17110_chromosome | emrR | *Phytobacter ursingii* | Pu-PT4d | | HEBHLD_04734 | BAC0559\|emrR\|sp\|P0ACR9\|MPRA_ECOLI | 90.857 | 175 | 16 | 0 | 1 | 175 | 1 | 175 | 4.55e-121 | 334 | 99 | BAC0559\|emrR\|sp\|P0ACR9\|MPRA_ECOLI |
| 17110_chromosome | fabI | *Phytobacter ursingii* | Pu-PT4d | | HEBHLD_03126 | BAC0156\|fabI\|sp\|P0AEK4\|FABI_ECOLI | 93.893 | 262 | 16 | 0 | 1 | 262 | 1 | 262 | 0 | 510 | 100 | BAC0156\|fabI\|sp\|P0AEK4\|FABI_ECOLI |
| 17110_chromosome | fieF/yiip | *Phytobacter ursingii* | Pu-PT4d | | HEBHLD_00114 | BAC0167\|fieF/yiip\|sp\|P69380\|FIEF_ECOLI | 87.671 | 292 | 36 | 0 | 1 | 292 | 1 | 292 | 0 | 516 | 99 | BAC0167\|fieF/yiip\|sp\|P69380\|FIEF_ECOLI |
| 17110_chromosome | glpF | *Phytobacter ursingii* | Pu-PT4d | | HEBHLD_00101 | BAC0181\|glpF\|sp\|P0AER0\|GLPF_ECOLI | 89.362 | 282 | 29 | 1 | 1 | 282 | 1 | 281 | 0 | 515 | 100 | BAC0181\|glpF\|sp\|P0AER0\|GLPF_ECOLI |
| 17110_chromosome | glpF | *Phytobacter ursingii* | Pu-PT4d | | HEBHLD_05113 | BAC0181\|glpF\|sp\|P0AER0\|GLPF_ECOLI | 92.308 | 78 | 6 | 0 | 1 | 78 | 1 | 78 | 2,22E-31 | 147 | 96 | BAC0181\|glpF\|sp\|P0AER0\|GLPF_ECOLI |
| 17110_chromosome | ibpA | *Phytobacter ursingii* | Pu-PT4d | | HEBHLD_00686 | BAC0194\|ibpA\|sp\|P0C054\|IBPA_ECOLI | 94.161 | 137 | 8 | 0 | 1 | 137 | 1 | 137 | 1.9e-95 | 266 | 100 | BAC0194\|ibpA\|sp\|P0C054\|IBPA_ECOLI |
| 17110_chromosome | ibpB | *Phytobacter ursingii* | Pu-PT4d | | HEBHLD_00685 | BAC0195\|ibpB\|sp\|P0C058\|IBPB_ECOLI | 80.986 | 142 | 27 | 0 | 1 | 142 | 1 | 142 | 5,01E-70 | 243 | 100 | BAC0195\|ibpB\|sp\|P0C058\|IBPB_ECOLI |
| 17110_chromosome | iclR | *Phytobacter ursingii* | Pu-PT4d | | HEBHLD_00761 | BAC0196\|iclR\|sp\|P16528\|ICLR_ECOLI | 87.226 | 274 | 35 | 0 | 1 | 274 | 1 | 274 | 0 | 495 | 99 | BAC0196\|iclR\|sp\|P16528\|ICLR_ECOLI |
| 17110_chromosome | kexD | *Phytobacter ursingii* | Pu-PT4d | | HEBHLD_03442 | BAC0492\|kexD\|tr\|A6TA71\|A6TA71_KLEP7 | 86.307 | 1037 | 142 | 0 | 1 | 1037 | 1 | 1037 | 0 | 1838 | 99 | BAC0492\|kexD\|tr\|A6TA71\|A6TA71_KLEP7 |
| 17110_chromosome | kpnE | *Phytobacter ursingii* | Pu-PT4d | | HEBHLD_03318 | BAC0476\|kpnE\|tr\|C4X7Z3\|C4X7Z3_KLEPN | 80 | 120 | 24 | 0 | 1 | 120 | 1 | 120 | 4.06e-64 | 186 | 100 | BAC0476\|kpnE\|tr\|C4X7Z3\|C4X7Z3_KLEPN |
| 17110_chromosome | kpnF | *Phytobacter ursingii* | Pu-PT4d | | HEBHLD_03317 | BAC0477\|kpnF\|tr\|C4X7Z4\|C4X7Z4_KLEPN | 82.569 | 109 | 19 | 0 | 1 | 109 | 1 | 109 | 3.55e-61 | 177 | 100 | BAC0477\|kpnF\|tr\|C4X7Z4\|C4X7Z4_KLEPN |
| 17110_chromosome | kpnO | *Phytobacter ursingii* | Pu-PT4d | | HEBHLD_04298 | BAC0529\|kpnO\|tr\|C4XBC3\|C4XBC3_KLEPN | 81.067 | 375 | 59 | 3 | 1 | 373 | 1 | 365 | 0 | 602 | 100 | BAC0529\|kpnO\|tr\|C4XBC3\|C4XBC3_KLEPN |
| 17110_chromosome | marA | *Phytobacter ursingii* | Pu-PT4d | | HEBHLD_03236 | BAC0560\|marA\|sp\|P0ACH5\|MARA_ECOLI | 92.126 | 127 | 10 | 0 | 1 | 127 | 1 | 127 | 2,63E-71 | 245 | 100 | BAC0560\|marA\|sp\|P0ACH5\|MARA_ECOLI |
| 17110_chromosome | marR | *Phytobacter ursingii* | Pu-PT4d | | HEBHLD_03235 | BAC0561\|marR\|sp\|P27245\|MARR_ECOLI | 87.5 | 144 | 18 | 0 | 11 | 154 | 1 | 144 | 5,68E-79 | 266 | 94 | BAC0561\|marR\|sp\|P27245\|MARR_ECOLI |
| 17110_chromosome | mdfA/cmr | *Phytobacter ursingii* | Pu-PT4d | | HEBHLD_02160 | BAC0208\|mdfA/cmr\|sp\|P0AEY8\|MDFA_ECO | 86.308 | 409 | 56 | 0 | 1 | 409 | 1 | 409 | 0 | 713 | 99 | BAC0208\|mdfA/cmr\|sp\|P0AEY8\|MDFA_ECOL |
| 17110_chromosome | mdtB/yegN | *Phytobacter ursingii* | Pu-PT4d | | HEBHLD_04187 | BAC0211\|mdtB/yegN\|sp\|P76398\|MDTB_ECO | 89.904 | 1040 | 105 | 0 | 1 | 1040 | 1 | 1040 | 0 | 1832 | 100 | BAC0211\|mdtB/yegN\|sp\|P76398\|MDTB_ECOL |
| 17110_chromosome | mdtC/yegO | *Phytobacter ursingii* | Pu-PT4d | | HEBHLD_04188 | BAC0212\|mdtC/yegO\|sp\|P76399\|MDTC_ECO | 89.951 | 1025 | 103 | 0 | 1 | 1025 | 1 | 1025 | 0 | 1828 | 100 | BAC0212\|mdtC/yegO\|sp\|P76399\|MDTC_ECO |
| 17110_chromosome | mdtG/yceE | *Phytobacter ursingii* | Pu-PT4d | | HEBHLD_03834 | BAC0215\|mdtG/yceE\|sp\|P25744\|MDTG_ECO | 84.328 | 402 | 60 | 1 | 2 | 403 | 5 | 403 | 0 | 660 | 98 | BAC0215\|mdtG/yceE\|sp\|P25744\|MDTG_ECO |
| 17110_chromosome | mdtK/ydhE | *Phytobacter ursingii* | Pu-PT4d | | HEBHLD_03540 | BAC0218\|mdtK/ydhE\|sp\|P37340\|MDTK_ECO | 88.84 | 457 | 51 | 0 | 1 | 457 | 1 | 457 | 0 | 810 | 100 | BAC0218\|mdtK/ydhE\|sp\|P37340\|MDTK_ECOL |
| 17110_chromosome | mgtA | *Phytobacter ursingii* | Pu-PT4d | | HEBHLD_01001 | BAC0087\|mgtA\|sp\|P0ABB8\|ATMA_ECOLI | 85.683 | 901 | 126 | 1 | 1 | 901 | 1 | 898 | 0 | 1607 | 100 | BAC0087\|mgtA\|sp\|P0ABB8\|ATMA_ECOLI |
| 17110_chromosome | mntH/yfeP | *Phytobacter ursingii* | Pu-PT4d | | HEBHLD_04447 | BAC0251\|mntH/yfeP\|sp\|P0A769\|MNTH_ECO | 89.563 | 412 | 43 | 0 | 1 | 412 | 1 | 412 | 0 | 728 | 100 | BAC0251\|mntH/yfeP\|sp\|P0A769\|MNTH_ECOL |
| 17110_chromosome | mntP/yebN | *Phytobacter ursingii* | Pu-PT4d | | HEBHLD_02559 | BAC0252\|mntP/yebN\|sp\|P76264\|MNTP_ECO | 84.409 | 186 | 29 | 0 | 1 | 186 | 1 | 186 | 3,61E-100 | 323 | 99 | BAC0252\|mntP/yebN\|sp\|P76264\|MNTP_ECO |
| 17110_chromosome | mntR | *Phytobacter ursingii* | Pu-PT4d | | HEBHLD_02114 | BAC0253\|mntR\|sp\|P0A9F1\|MNTR_ECOLI | 88.235 | 153 | 17 | 1 | 1 | 152 | 1 | 153 | 2.04e-93 | 263 | 97 | BAC0253\|mntR\|sp\|P0A9F1\|MNTR_ECOLI |
| 17110_chromosome | modA | *Phytobacter ursingii* | Pu-PT4d | | HEBHLD_02057 | BAC0609\|modA\|sp\|P37329\|MODA_ECOLI | 84.314 | 255 | 40 | 0 | 1 | 255 | 1 | 255 | 2,11E-145 | 443 | 99 | BAC0609\|modA\|sp\|P37329\|MODA_ECOLI |
| 17110_chromosome | modB | *Phytobacter ursingii* | Pu-PT4d | | HEBHLD_02058 | BAC0610\|modB\|sp\|P0AF01\|MODB_ECOLI | 92.576 | 229 | 17 | 0 | 1 | 229 | 1 | 229 | 1,09E-125 | 391 | 100 | BAC0610\|modB\|sp\|P0AF01\|MODB_ECOLI |
| 17110_chromosome | modC | *Phytobacter ursingii* | Pu-PT4d | | HEBHLD_02059 | BAC0611\|modC\|sp\|P09833\|MODC_ECOLI | 86.648 | 352 | 47 | 0 | 1 | 352 | 1 | 352 | 0 | 590 | 100 | BAC0611\|modC\|sp\|P09833\|MODC_ECOLI |
| 17110_chromosome | ncrA | *Phytobacter ursingii* | Pu-PT4d | | HEBHLD_05244 | BAC0698\|ncrA\|tr\|Q1KLR2\|Q1KLR2_SERMA | 82.407 | 432 | 76 | 0 | 1 | 432 | 1 | 432 | 0 | 718 | 100 | BAC0698\|ncrA\|tr\|Q1KLR2\|Q1KLR2_SERMA |
| 17110_chromosome | ncrC | *Phytobacter ursingii* | Pu-PT4d | | HEBHLD_05242 | BAC0265\|ncrC\|tr\|D5CKG5\|D5CKG5_ENTCC | 86.649 | 382 | 43 | 2 | 1 | 382 | 1 | 374 | 0 | 683 | 99 | BAC0265\|ncrC\|tr\|D5CKG5\|D5CKG5_ENTCC |
| 17110_chromosome | nfsA | *Phytobacter ursingii* | Pu-PT4d | | HEBHLD_02173 | BAC0540\|nfsA\|sp\|P17117\|NFSA_ECOLI | 82.083 | 240 | 43 | 0 | 1 | 240 | 1 | 240 | 1,55E-129 | 402 | 100 | BAC0540\|nfsA\|sp\|P17117\|NFSA_ECOLI |
| 17110_chromosome | nikA | *Phytobacter ursingii* | Pu-PT4d | | HEBHLD_00372 | BAC0270\|nikA\|sp\|P33590\|NIKA_ECOLI | 81.071 | 523 | 99 | 0 | 1 | 523 | 2 | 524 | 0 | 896 | 100 | BAC0270\|nikA\|sp\|P33590\|NIKA_ECOLI |
| 17110_chromosome | nikB | *Phytobacter ursingii* | Pu-PT4d | | HEBHLD_00373 | BAC0271\|nikB\|sp\|P33591\|NIKB_ECOLI | 83.758 | 314 | 51 | 0 | 1 | 314 | 1 | 314 | 0 | 548 | 100 | BAC0271\|nikB\|sp\|P33591\|NIKB_ECOLI |
| 17110_chromosome | nikC | *Phytobacter ursingii* | Pu-PT4d | | HEBHLD_00374 | BAC0272\|nikC\|sp\|P0AFA9\|NIKC_ECOLI | 84.477 | 277 | 43 | 0 | 1 | 277 | 1 | 277 | 2,11E-146 | 447 | 100 | BAC0272\|nikC\|sp\|P0AFA9\|NIKC_ECOLI |
| 17110_chromosome | nikR | *Phytobacter ursingii* | Pu-PT4d | | HEBHLD_00377 | BAC0275\|nikR\|sp\|P0A6Z6\|NIKR_ECOLI | 85.606 | 132 | 19 | 0 | 1 | 132 | 1 | 132 | 6.87e-72 | 207 | 89 | BAC0275\|nikR\|sp\|P0A6Z6\|NIKR_ECOLI |
| 17110_chromosome | nirB | *Phytobacter ursingii* | Pu-PT4d | | HEBHLD_05243 | BAC0277\|nirB\|tr\|Q6RUG2\|Q6RUG2_KLEOX | 85.393 | 89 | 13 | 0 | 1 | 89 | 1 | 89 | 6,43E-39 | 158 | 100 | BAC0277\|nirB\|tr\|Q6RUG2\|Q6RUG2_KLEOX |
| 17110_chromosome | ostA/lptD | *Phytobacter ursingii* | Pu-PT4d | | HEBHLD_01205 | BAC0296\|ostA/lptD\|sp\|P31554\|LPTD_ECOLI | 82.015 | 784 | 137 | 3 | 9 | 788 | 1 | 784 | 0 | 1363 | 99 | BAC0296\|ostA/lptD\|sp\|P31554\|LPTD_ECOLI |
| 17110_chromosome | oxyRkp | *Phytobacter ursingii* | Pu-PT4d | | HEBHLD_00070 | BAC0536\|oxyRkp\|tr\|C4WZN6\|C4WZN6_KLE | 97.705 | 305 | 7 | 0 | 1 | 305 | 1 | 305 | 0 | 611 | 100 | BAC0536\|oxyRkp\|tr\|C4WZN6\|C4WZN6_KLEP |
| 17110_chromosome | phoB | *Phytobacter ursingii* | Pu-PT4d | | HEBHLD_03697 | BAC0530\|phoB\|tr\|C4X6T6\|C4X6T6_KLEPN | 90.541 | 222 | 21 | 0 | 1 | 222 | 15 | 236 | 3,08E-135 | 415 | 99 | BAC0530\|phoB\|tr\|C4X6T6\|C4X6T6_KLEPN |
| 17110_chromosome | phoR | *Phytobacter ursingii* | Pu-PT4d | | HEBHLD_03698 | BAC0531\|phoR\|tr\|C4X6T5\|C4X6T5_KLEPN | 81.172 | 478 | 89 | 1 | 1 | 477 | 5 | 482 | 0 | 823 | 99 | BAC0531\|phoR\|tr\|C4X6T5\|C4X6T5_KLEPN |
| 17110_chromosome | pitA | *Phytobacter ursingii* | Pu-PT4d | | HEBHLD_00406 | BAC0312\|pitA\|sp\|P0AFJ7\|PITA_ECOLI | 85.772 | 499 | 70 | 1 | 1 | 498 | 1 | 499 | 0 | 848 | 100 | BAC0312\|pitA\|sp\|P0AFJ7\|PITA_ECOLI |
| 17110_chromosome | pstA | *Phytobacter ursingii* | Pu-PT4d | | HEBHLD_00716 | BAC0315\|pstA\|sp\|P07654\|PSTA_ECOLI | 91.186 | 295 | 26 | 0 | 1 | 295 | 1 | 295 | 0 | 541 | 100 | BAC0315\|pstA\|sp\|P07654\|PSTA_ECOLI |
| 17110_chromosome | pstB | *Phytobacter ursingii* | Pu-PT4d | | HEBHLD_00715 | BAC0316\|pstB\|sp\|P0AAH0\|PSTB_ECOLI | 97.276 | 257 | 7 | 0 | 1 | 257 | 1 | 257 | 0 | 526 | 100 | BAC0316\|pstB\|sp\|P0AAH0\|PSTB_ECOLI |
| 17110_chromosome | pstC | *Phytobacter ursingii* | Pu-PT4d | | HEBHLD_00717 | BAC0317\|pstC\|sp\|P0AGH8\|PSTC_ECOLI | 94.671 | 319 | 17 | 0 | 1 | 319 | 1 | 319 | 0 | 593 | 100 | BAC0317\|pstC\|sp\|P0AGH8\|PSTC_ECOLI |
| 17110_chromosome | pstS | *Phytobacter ursingii* | Pu-PT4d | | HEBHLD_00718 | BAC0318\|pstS\|sp\|P0AG82\|PSTS_ECOLI | 87.861 | 346 | 42 | 0 | 1 | 346 | 1 | 346 | 0 | 602 | 100 | BAC0318\|pstS\|sp\|P0AG82\|PSTS_ECOLI |
| 17110_chromosome | rcnR/yohL | *Phytobacter ursingii* | Pu-PT4d | | HEBHLD_04604 | BAC0332\|rcnR/yohL\|sp\|P64530\|RCNR_ECO | 87.778 | 90 | 11 | 0 | 1 | 90 | 1 | 90 | 2,35E-39 | 161 | 100 | BAC0332\|rcnR/yohL\|sp\|P64530\|RCNR_ECOL |
| 17110_chromosome | robA | *Phytobacter ursingii* | Pu-PT4d | | HEBHLD_01142 | BAC0334\|robA\|sp\|P0ACI0\|ROB_ECOLI | 82.007 | 289 | 52 | 0 | 1 | 289 | 1 | 289 | 0 | 498 | 100 | BAC0334\|robA\|sp\|P0ACI0\|ROB_ECOLI |
| 17110_chromosome | rpoS | *Phytobacter ursingii* | Pu-PT4d | | HEBHLD_04819 | BAC0335\|rpoS\|sp\|P35540\|RPOS_SHIFL | 98.788 | 330 | 4 | 0 | 1 | 330 | 1 | 330 | 0 | 652 | 100 | BAC0335\|rpoS\|sp\|P35540\|RPOS_SHIFL |
| 17110_chromosome | smdA | *Phytobacter ursingii* | Pu-PT4d | | HEBHLD_01597 | BAC0353\|smdA\|tr\|A7VN01\|A7VN01_SERMA | 81.431 | 587 | 109 | 0 | 1 | 587 | 1 | 587 | 0 | 954 | 100 | BAC0353\|smdA\|tr\|A7VN01\|A7VN01_SERMA |
| 17110_chromosome | sodA | *Phytobacter ursingii* | Pu-PT4d | | HEBHLD_00121 | BAC0368\|sodA\|sp\|P00448\|SODM_ECOLI | 97.087 | 206 | 6 | 0 | 1 | 206 | 1 | 206 | 1,32E-136 | 417 | 100 | BAC0368\|sodA\|sp\|P00448\|SODM_ECOLI |
| 17110_chromosome | sodB | *Phytobacter ursingii* | Pu-PT4d | | HEBHLD_03528 | BAC0707\|sodB\|sp\|P0AGD3\|SODF_ECOLI | 90.674 | 193 | 18 | 0 | 1 | 193 | 1 | 193 | 4.61e-133 | 366 | 100 | BAC0707\|sodB\|sp\|P0AGD3\|SODF_ECOLI |
| 17110_chromosome | soxR | *Phytobacter ursingii* | Pu-PT4d | | HEBHLD_00829 | BAC0370\|soxR\|sp\|P0ACS2\|SOXR_ECOLI | 90.132 | 152 | 15 | 0 | 1 | 152 | 1 | 152 | 3.24e-102 | 285 | 100 | BAC0370\|soxR\|sp\|P0ACS2\|SOXR_ECOLI |
| 17110_chromosome | soxS | *Phytobacter ursingii* | Pu-PT4d | | HEBHLD_00828 | BAC0371\|soxS\|sp\|P0A9E2\|SOXS_ECOLI | 90.476 | 105 | 10 | 0 | 1 | 105 | 1 | 105 | 4.9e-69 | 197 | 98 | BAC0371\|soxS\|sp\|P0A9E2\|SOXS_ECOLI |
| 17110_chromosome | sugE | *Phytobacter ursingii* | Pu-PT4d | | HEBHLD_00886 | BAC0378\|sugE\|sp\|P69937\|SUGE_ECOLI | 87.5 | 104 | 13 | 0 | 1 | 104 | 1 | 104 | 2.53e-59 | 172 | 99 | BAC0378\|sugE\|sp\|P69937\|SUGE_ECOLI |
| 17110_chromosome | tolC | *Phytobacter ursingii* | Pu-PT4d | | HEBHLD_05195 | BAC0393\|tolC\|sp\|P02930\|TOLC_ECOLI | 86.777 | 484 | 60 | 2 | 1 | 480 | 1 | 484 | 0 | 823 | 99 | BAC0393\|tolC\|sp\|P02930\|TOLC_ECOLI |
| 17110_chromosome | ychH | *Phytobacter ursingii* | Pu-PT4d | | HEBHLD_02811 | BAC0434\|ychH\|sp\|P0AB49\|YCHH_ECOLI | 86.957 | 92 | 11 | 1 | 1 | 91 | 1 | 92 | 1,89E-30 | 139 | 100 | BAC0434\|ychH\|sp\|P0AB49\|YCHH_ECOLI |
| 17110_chromosome | yieF | *Phytobacter ursingii* | Pu-PT4d | | HEBHLD_00709 | BAC0541\|yieF\|sp\|P0AGE6\|YIEF_ECOLI | 83.422 | 187 | 31 | 0 | 1 | 187 | 1 | 187 | 8,88E-103 | 327 | 99 | BAC0541\|yieF\|sp\|P0AGE6\|YIEF_ECOLI |
| 17110_chromosome | zntR/yhdM | *Phytobacter ursingii* | Pu-PT4d | | HEBHLD_05528 | BAC0462\|zntR/yhdM\|sp\|P0ACS5\|ZNTR_ECO | 86.429 | 140 | 19 | 0 | 1 | 140 | 1 | 140 | 8.27e-91 | 255 | 99 | BAC0462\|zntR/yhdM\|sp\|P0ACS5\|ZNTR_ECO |
| 17110_chromosome | znuB/yebI | *Phytobacter ursingii* | Pu-PT4d | | HEBHLD_02515 | BAC0464\|znuB/yebI\|sp\|P39832\|ZNUB_ECOL | 92.337 | 261 | 20 | 0 | 1 | 261 | 1 | 261 | 7,69E-158 | 475 | 100 | BAC0464\|znuB/yebI\|sp\|P39832\|ZNUB_ECOLI |
| 17110_chromosome | znuC/yebM | *Phytobacter ursingii* | Pu-PT4d | | HEBHLD_02516 | BAC0465\|znuC/yebM\|sp\|P0A9X1\|ZNUC_EC | 88 | 250 | 30 | 0 | 1 | 250 | 1 | 250 | 6,78E-149 | 449 | 99 | BAC0465\|znuC/yebM\|sp\|P0A9X1\|ZNUC_ECO |
| 17110_chromosome | zraR/hydH | *Phytobacter ursingii* | Pu-PT4d | | HEBHLD_00194 | BAC0467\|zraR/hydH\|sp\|P14375\|ZRAR_ECO | 82.432 | 444 | 74 | 2 | 1 | 443 | 1 | 441 | 0 | 736 | 100 | BAC0467\|zraR/hydH\|sp\|P14375\|ZRAR_ECOL |
| 17110_chromosome | zupT/ygiE | *Phytobacter ursingii* | Pu-PT4d | | HEBHLD_05199 | BAC0469\|zupT/ygiE\|sp\|P0A8H3\|ZUPT_ECO | 88.803 | 259 | 27 | 1 | 1 | 259 | 1 | 257 | 1,59E-140 | 431 | 100 | BAC0469\|zupT/ygiE\|sp\|P0A8H3\|ZUPT_ECOL |
| 17110_chromosome | zur/yjbK | *Phytobacter ursingii* | Pu-PT4d | | HEBHLD_00811 | BAC0470\|zur/yjbK\|sp\|P0AC51\|ZUR_ECOLI | 88.304 | 171 | 20 | 0 | 1 | 171 | 1 | 171 | 1.9e-114 | 317 | 100 | BAC0470\|zur/yjbK\|sp\|P0AC51\|ZUR_ECOLI |
| 17110_plasmid_1 | arsA | *Phytobacter ursingii* | Pu-PT4d | 9 | GPd-PTNLL_0013 | BAC0030\|arsA\|sp\|P52145\|ARSA2_ECOLX | 99.142 | 583 | 5 | 0 | 1 | 583 | 1 | 583 | 0 | 1181 | 100 | BAC0030\|arsA\|sp\|P52145\|ARSA2_ECOLX |
| 17110_plasmid_1 | arsB | *Phytobacter ursingii* | Pu-PT4d | 9 | GPd-PTNLL_0012 | BAC0576\|arsB\|sp\|P52146\|ARSB2_ECOLX | 99.534 | 429 | 2 | 0 | 1 | 429 | 1 | 429 | 0 | 822 | 100 | BAC0576\|arsB\|sp\|P52146\|ARSB2_ECOLX |
| 17110_plasmid_1 | arsC | *Phytobacter ursingii* | Pu-PT4d | 9 | GPd-PTNLL_0011 | BAC0583\|arsC\|sp\|P52147\|ARSC2_ECOLX | 99.291 | 141 | 1 | 0 | 1 | 141 | 1 | 141 | 1.43e-102 | 285 | 100 | BAC0583\|arsC\|sp\|P52147\|ARSC2_ECOLX |
| 17110_plasmid_1 | arsD | *Phytobacter ursingii* | Pu-PT4d | 9 | GPd-PTNLL_0014 | BAC0587\|arsD\|sp\|P52148\|ARSD2_ECOLX | 98.333 | 120 | 2 | 0 | 1 | 120 | 1 | 120 | 1,76E-71 | 245 | 100 | BAC0587\|arsD\|sp\|P52148\|ARSD2_ECOLX |
| 17110_plasmid_1 | arsR | *Phytobacter ursingii* | Pu-PT4d | 9 | GPd-PTNLL_0015 | BAC0591\|arsR\|sp\|P52144\|ARSR2_ECOLX | 100 | 117 | 0 | 0 | 1 | 117 | 1 | 117 | 2.09e-84 | 237 | 100 | BAC0591\|arsR\|sp\|P52144\|ARSR2_ECOLX |
| 17110_plasmid_1 | merA | *Phytobacter ursingii* | Pu-PT4d | 9 | GPd-PTNLL_0032 | sp\|P94702\|MERA_ENTAG | 99.643 | 561 | 2 | 0 | 1 | 561 | 1 | 561 | 0 | 1133 | 100 | sp\|P94702\|MERA_ENTAG |
| 17110_plasmid_1 | merA | *Phytobacter ursingii* | Pu-PT4d | 9 | GPd-PTNLL_0174 | sp\|P94702\|MERA_ENTAG | 99.643 | 561 | 2 | 0 | 1 | 561 | 1 | 561 | 0 | 1133 | 100 | sp\|P94702\|MERA_ENTAG |
| 17110_plasmid_1 | merC | *Phytobacter ursingii* | Pu-PT4d | 9 | GPd-PTNLL_0033 | BAC0664\|merC\|tr\|O66048\|O66048_PSEST | 80.142 | 141 | 28 | 0 | 1 | 141 | 1 | 141 | 2,01E-63 | 226 | 100 | BAC0664\|merC\|tr\|O66048\|O66048_PSEST |

| | | | | | | | | | | | | | | | | | | |
|---|---|---|---|---|---|---|---|---|---|---|---|---|---|---|---|---|---|---|
| 17110_plasmid_1 | merC | *Phytobacter ursingii* | Pu-PT4d | 9 | GPd-PTNLL_0175 | BAC0664\|merC\|tr\|O66048\|O66048_PSEST | 80.142 | 141 | 28 | 0 | 1 | 141 | 1 | 141 | 2,01E-63 | 226 | 100 | BAC0664\|merC\|tr\|O66048\|O66048_PSEST |
| 17110_plasmid_1 | merD | *Phytobacter ursingii* | Pu-PT4d | 9 | GPd-PTNLL_0031 | sp\|P0A2Q7\|MERD_ENTAG | 100 | 121 | 0 | 0 | 1 | 121 | 1 | 121 | 1.72e-83 | 235 | 100 | sp\|P0A2Q7\|MERD_ENTAG |
| 17110_plasmid_1 | merD | *Phytobacter ursingii* | Pu-PT4d | 9 | GPd-PTNLL_0173 | sp\|P0A2Q7\|MERD_ENTAG | 100 | 121 | 0 | 0 | 1 | 121 | 1 | 121 | 1.72e-83 | 235 | 100 | sp\|P0A2Q7\|MERD_ENTAG |
| 17110_plasmid_1 | merE | *Phytobacter ursingii* | Pu-PT4d | 9 | GPd-PTNLL_0030 | BAC0672\|merE\|tr\|Q79BE4\|Q79BE4_PSEST | 96.154 | 78 | 3 | 0 | 1 | 78 | 1 | 78 | 2,00E-51 | 150 | 100 | BAC0672\|merE\|tr\|Q79BE4\|Q79BE4_PSEST |
| 17110_plasmid_1 | merE | *Phytobacter ursingii* | Pu-PT4d | 9 | GPd-PTNLL_0172 | BAC0672\|merE\|tr\|Q79BE4\|Q79BE4_PSEST | 96.154 | 78 | 3 | 0 | 1 | 78 | 1 | 78 | 2,00E-51 | 150 | 100 | BAC0672\|merE\|tr\|Q79BE4\|Q79BE4_PSEST |
| 17110_plasmid_1 | merP | *Phytobacter ursingii* | Pu-PT4d | 9 | GPd-PTNLL_0034 | sp\|P0A218\|MERP_ENTCL | 100 | 91 | 0 | 0 | 1 | 91 | 1 | 91 | 9,90E-49 | 182 | 100 | sp\|P0A218\|MERP_ENTCL |
| 17110_plasmid_1 | merP | *Phytobacter ursingii* | Pu-PT4d | 9 | GPd-PTNLL_0176 | sp\|P0A218\|MERP_ENTCL | 100 | 91 | 0 | 0 | 1 | 91 | 1 | 91 | 9,90E-49 | 182 | 100 | sp\|P0A218\|MERP_ENTCL |
| 17110_plasmid_1 | merR | *Phytobacter ursingii* | Pu-PT4d | 9 | GPd-PTNLL_0036 | BAC0689\|merR\|tr\|Q934S8\|Q934S8_THIFE | 88.742 | 151 | 17 | 0 | 1 | 151 | 1 | 151 | 1.76e-98 | 275 | 100 | BAC0689\|merR\|tr\|Q934S8\|Q934S8_THIFE |
| 17110_plasmid_1 | merR | *Phytobacter ursingii* | Pu-PT4d | 9 | GPd-PTNLL_0178 | BAC0689\|merR\|tr\|Q934S8\|Q934S8_THIFE | 88.742 | 151 | 17 | 0 | 1 | 151 | 1 | 151 | 1.76e-98 | 275 | 100 | BAC0689\|merR\|tr\|Q934S8\|Q934S8_THIFE |
| 17110_plasmid_1 | merT | *Phytobacter ursingii* | Pu-PT4d | 9 | GPd-PTNLL_0035 | sp\|P94700\|MERT_ENTAG | 100 | 120 | 0 | 0 | 2 | 121 | 7 | 126 | 2.75e-84 | 237 | 99 | sp\|P94700\|MERT_ENTAG |
| 17110_plasmid_1 | merT | *Phytobacter ursingii* | Pu-PT4d | 9 | GPd-PTNLL_0177 | sp\|P94700\|MERT_ENTAG | 100 | 120 | 0 | 0 | 2 | 121 | 7 | 126 | 2.75e-84 | 237 | 99 | sp\|P94700\|MERT_ENTAG |
| 17110_plasmid_1 | pcoA | *Phytobacter ursingii* | Pu-PT4d | 9 | GPd-PTNLL_0111 | BAC0303\|pcoA\|sp\|Q47452\|PCOA_ECOLX | 100 | 605 | 0 | 0 | 1 | 605 | 1 | 605 | 0 | 1255 | 100 | BAC0303\|pcoA\|sp\|Q47452\|PCOA_ECOLX |
| 17110_plasmid_1 | pcoB | *Phytobacter ursingii* | Pu-PT4d | 9 | GPd-PTNLL_0112 | BAC0304\|pcoB\|sp\|Q47453\|PCOB_ECOLX | 99.662 | 296 | 1 | 0 | 1 | 296 | 1 | 296 | 0 | 607 | 100 | BAC0304\|pcoB\|sp\|Q47453\|PCOB_ECOLX |
| 17110_plasmid_1 | pcoC | *Phytobacter ursingii* | Pu-PT4d | 9 | GPd-PTNLL_0113 | BAC0305\|pcoC\|sp\|Q47454\|PCOC_ECOLX | 100 | 126 | 0 | 0 | 1 | 126 | 1 | 126 | 1,04E-75 | 256 | 100 | BAC0305\|pcoC\|sp\|Q47454\|PCOC_ECOLX |
| 17110_plasmid_1 | pcoD | *Phytobacter ursingii* | Pu-PT4d | 9 | GPd-PTNLL_0114 | BAC0306\|pcoD\|sp\|Q47455\|PCOD_ECOLX | 100 | 309 | 0 | 0 | 1 | 309 | 1 | 309 | 0 | 612 | 100 | BAC0306\|pcoD\|sp\|Q47455\|PCOD_ECOLX |
| 17110_plasmid_1 | pcoE | *Phytobacter ursingii* | Pu-PT4d | 9 | GPd-PTNLL_0117 | BAC0307\|pcoE\|sp\|Q47459\|PCOE_ECOLX | 90.972 | 144 | 13 | 0 | 1 | 144 | 1 | 144 | 1.94e-83 | 237 | 100 | BAC0307\|pcoE\|sp\|Q47459\|PCOE_ECOLX |
| 17110_plasmid_1 | pcoR | *Phytobacter ursingii* | Pu-PT4d | 9 | GPd-PTNLL_0115 | BAC0308\|pcoR\|sp\|Q47456\|PCOR_ECOLX | 100 | 226 | 0 | 0 | 1 | 226 | 1 | 226 | 6,75E-153 | 457 | 100 | BAC0308\|pcoR\|sp\|Q47456\|PCOR_ECOLX |
| 17110_plasmid_1 | pcoS | *Phytobacter ursingii* | Pu-PT4d | 9 | GPd-PTNLL_0116 | BAC0309\|pcoS\|sp\|Q47457\|PCOS_ECOLX | 98.712 | 466 | 6 | 0 | 1 | 466 | 1 | 466 | 0 | 945 | 100 | BAC0309\|pcoS\|sp\|Q47457\|PCOS_ECOLX |
| 17110_plasmid_1 | qacEdelta1 | *Phytobacter ursingii* | Pu-PT4d | 9 | GPd-PTNLL_0200 | BAC0323\|qacEdelta1\|tr\|Q7BQY4\|Q7BQY4_P | 100 | 115 | 0 | 0 | 1 | 115 | 1 | 115 | 2,07E-61 | 219 | 100 | BAC0323\|qacEdelta1\|tr\|Q7BQY4\|Q7BQY4_PS |
| 17110_plasmid_1 | silA | *Phytobacter ursingii* | Pu-PT4d | 9 | GPd-PTNLL_0103 | BAC0341\|silA\|sp\|Q9ZHC9\|SILA_SALTM | 99.141 | 1048 | 9 | 0 | 1 | 1048 | 1 | 1048 | 0 | 2103 | 100 | BAC0341\|silA\|sp\|Q9ZHC9\|SILA_SALTM |
| 17110_plasmid_1 | silB | *Phytobacter ursingii* | Pu-PT4d | 9 | GPd-PTNLL_0102 | BAC0342\|silB\|sp\|Q9ZHD0\|SILB_SALTM | 96.047 | 430 | 17 | 0 | 1 | 430 | 1 | 430 | 0 | 857 | 100 | BAC0342\|silB\|sp\|Q9ZHD0\|SILB_SALTM |
| 17110_plasmid_1 | silC | *Phytobacter ursingii* | Pu-PT4d | 9 | GPd-PTNLL_0100 | BAC0343\|silC\|sp\|Q9ZHD2\|SILC_SALTM | 96.746 | 461 | 15 | 0 | 1 | 461 | 1 | 461 | 0 | 908 | 100 | BAC0343\|silC\|sp\|Q9ZHD2\|SILC_SALTM |
| 17110_plasmid_1 | silE | *Phytobacter ursingii* | Pu-PT4d | 9 | GPd-PTNLL_0097 | BAC0344\|silE\|sp\|Q9Z4N3\|SILE_SALTM | 86.014 | 143 | 20 | 0 | 1 | 143 | 1 | 143 | 3,92E-72 | 248 | 100 | BAC0344\|silE\|sp\|Q9Z4N3\|SILE_SALTM |
| 17110_plasmid_1 | silF | *Phytobacter ursingii* | Pu-PT4d | 9 | GPd-PTNLL_0101 | tr\|R4WBT7\|R4WBT7_KLEPN | 97.436 | 117 | 3 | 0 | 1 | 117 | 1 | 117 | 1.37e-82 | 232 | 100 | tr\|R4WBT7\|R4WBT7_KLEPN |
| 17110_plasmid_1 | silP | *Phytobacter ursingii* | Pu-PT4d | 9 | GPd-PTNLL_0105 | BAC0346\|silP\|sp\|Q9ZHC7\|SILP_SALTM | 96.748 | 369 | 11 | 1 | 1 | 368 | 11 | 379 | 0 | 753 | 99 | BAC0346\|silP\|sp\|Q9ZHC7\|SILP_SALTM |
| 17110_plasmid_1 | silP | *Phytobacter ursingii* | Pu-PT4d | 9 | GPd-PTNLL_0106 | BAC0346\|silP\|sp\|Q9ZHC7\|SILP_SALTM | 99.553 | 447 | 2 | 0 | 6 | 452 | 378 | 824 | 0 | 878 | 99 | BAC0346\|silP\|sp\|Q9ZHC7\|SILP_SALTM |
| 17110_plasmid_1 | silR | *Phytobacter ursingii* | Pu-PT4d | 9 | GPd-PTNLL_0099 | BAC0347\|silR\|sp\|Q9ZHD3\|SILR_SALTM | 92.982 | 228 | 14 | 2 | 1 | 226 | 1 | 228 | 1,07E-136 | 419 | 100 | BAC0347\|silR\|sp\|Q9ZHD3\|SILR_SALTM |
| 17110_plasmid_1 | silS | *Phytobacter ursingii* | Pu-PT4d | 9 | GPd-PTNLL_0098 | BAC0348\|silS\|sp\|Q9ZHD4\|SILS_SALTM | 91.498 | 494 | 38 | 3 | 1 | 490 | 1 | 494 | 0 | 907 | 99 | BAC0348\|silS\|sp\|Q9ZHD4\|SILS_SALTM |
| 17232_plasmid_0 | merA | *Phytobacter diazotrophicus* | Pd-PT1 | 1 | LIGJLK_0028 | sp\|P94702\|MERA_ENTAG | 99.465 | 561 | 3 | 0 | 1 | 561 | 1 | 561 | 0 | 1131 | 100 | sp\|P94702\|MERA_ENTAG |
| 17232_plasmid_0 | merC | *Phytobacter diazotrophicus* | Pd-PT1 | 1 | LIGJLK_0027 | BAC0664\|merC\|tr\|O66048\|O66048_PSEST | 80.142 | 141 | 28 | 0 | 1 | 141 | 1 | 141 | 2,01E-63 | 226 | 100 | BAC0664\|merC\|tr\|O66048\|O66048_PSEST |
| 17232_plasmid_0 | merD | *Phytobacter diazotrophicus* | Pd-PT1 | 1 | LIGJLK_0029 | sp\|P0A2Q7\|MERD_ENTAG | 100 | 121 | 0 | 0 | 1 | 121 | 1 | 121 | 1.72e-83 | 235 | 100 | sp\|P0A2Q7\|MERD_ENTAG |
| 17232_plasmid_0 | merE | *Phytobacter diazotrophicus* | Pd-PT1 | 1 | LIGJLK_0030 | BAC0672\|merE\|tr\|Q79BE4\|Q79BE4_PSEST | 96.154 | 78 | 3 | 0 | 1 | 78 | 1 | 78 | 2,00E-51 | 150 | 100 | BAC0672\|merE\|tr\|Q79BE4\|Q79BE4_PSEST |
| 17232_plasmid_0 | merP | *Phytobacter diazotrophicus* | Pd-PT1 | 1 | LIGJLK_0026 | sp\|P0A218\|MERP_ENTCL | 100 | 91 | 0 | 0 | 1 | 91 | 1 | 91 | 9,90E-49 | 182 | 100 | sp\|P0A218\|MERP_ENTCL |
| 17232_plasmid_0 | merR | *Phytobacter diazotrophicus* | Pd-PT1 | 1 | LIGJLK_0024 | BAC0689\|merR\|tr\|Q934S8\|Q934S8_THIFE | 88.742 | 151 | 17 | 0 | 1 | 151 | 1 | 151 | 1.76e-98 | 275 | 100 | BAC0689\|merR\|tr\|Q934S8\|Q934S8_THIFE |
| 17232_plasmid_0 | merT | *Phytobacter diazotrophicus* | Pd-PT1 | 1 | LIGJLK_0025 | sp\|P94700\|MERT_ENTAG | 100 | 120 | 0 | 0 | 2 | 121 | 7 | 126 | 2.75e-84 | 237 | 99 | sp\|P94700\|MERT_ENTAG |
| 17232_chromosome | acrA | *Phytobacter diazotrophicus* | Pd-PT1 | | COENKE_03702 | BAC0005\|acrA\|sp\|P0AE06\|ACRA_ECOLI | 84.171 | 398 | 62 | 1 | 1 | 398 | 1 | 397 | 0 | 642 | 100 | BAC0005\|acrA\|sp\|P0AE06\|ACRA_ECOLI |
| 17232_chromosome | acrB | *Phytobacter diazotrophicus* | Pd-PT1 | | COENKE_03703 | BAC0006\|acrB\|sp\|P31224\|ACRB_ECOLI | 89.228 | 1049 | 113 | 0 | 1 | 1049 | 1 | 1049 | 0 | 1907 | 100 | BAC0006\|acrB\|sp\|P31224\|ACRB_ECOLI |
| 17232_chromosome | acrD | *Phytobacter diazotrophicus* | Pd-PT1 | | COENKE_02577 | BAC0563\|acrD\|tr\|Q8ZN77\|Q8ZN77_SALTY | 90.725 | 1035 | 96 | 0 | 1 | 1035 | 1 | 1035 | 0 | 1945 | 99 | BAC0563\|acrD\|tr\|Q8ZN77\|Q8ZN77_SALTY |
| 17232_chromosome | actP/yjcG | *Phytobacter diazotrophicus* | Pd-PT1 | | COENKE_04859 | BAC0564\|actP/yjcG\|sp\|P32705\|ACTP_ECOL | 90.71 | 549 | 51 | 0 | 1 | 549 | 1 | 549 | 0 | 1009 | 100 | BAC0564\|actP/yjcG\|sp\|P32705\|ACTP_ECOLI |
| 17232_chromosome | arsB | *Phytobacter diazotrophicus* | Pd-PT1 | | COENKE_04807 | BAC0577\|arsB\|sp\|P74985\|ARSB_YEREN | 90.443 | 429 | 41 | 0 | 1 | 429 | 1 | 429 | 0 | 769 | 100 | BAC0577\|arsB\|sp\|P74985\|ARSB_YEREN |
| 17232_chromosome | arsC | *Phytobacter diazotrophicus* | Pd-PT1 | | COENKE_00614 | BAC0584\|arsC\|sp\|O50595\|ARSC_ACIMA | 92.199 | 141 | 11 | 0 | 1 | 141 | 1 | 141 | 3,26E-80 | 269 | 100 | BAC0584\|arsC\|sp\|O50595\|ARSC_ACIMA |
| 17232_chromosome | arsC | *Phytobacter diazotrophicus* | Pd-PT1 | | COENKE_04808 | BAC0584\|arsC\|sp\|O50595\|ARSC_ACIMA | 83.688 | 141 | 23 | 0 | 1 | 141 | 1 | 141 | 3,01E-75 | 256 | 100 | BAC0584\|arsC\|sp\|O50595\|ARSC_ACIMA |
| 17232_chromosome | arsH | *Phytobacter diazotrophicus* | Pd-PT1 | | COENKE_04805 | BAC0034\|arsH\|tr\|E8PS81\|E8PS81_YERPE | 92.241 | 232 | 18 | 0 | 1 | 232 | 1 | 232 | 7,10E-150 | 450 | 100 | BAC0034\|arsH\|tr\|E8PS81\|E8PS81_YERPE |
| 17232_chromosome | arsR | *Phytobacter diazotrophicus* | Pd-PT1 | | COENKE_04806 | BAC0588\|arsR\|tr\|P74986\|P74986_YEREN | 82.178 | 101 | 17 | 1 | 1 | 100 | 1 | 101 | 9.43e-59 | 172 | 94 | BAC0588\|arsR\|tr\|P74986\|P74986_YEREN |
| 17232_chromosome | baeR | *Phytobacter diazotrophicus* | Pd-PT1 | | COENKE_01072 | BAC0039\|baeR\|sp\|P69228\|BAER_ECOLI | 93.75 | 240 | 15 | 0 | 1 | 240 | 1 | 240 | 7,63E-154 | 461 | 100 | BAC0039\|baeR\|sp\|P69228\|BAER_ECOLI |
| 17232_chromosome | bcr | *Phytobacter diazotrophicus* | Pd-PT1 | | COENKE_04508 | BAC0041\|bcr\|sp\|P28246\|BCR_ECOLI | 85.859 | 396 | 56 | 0 | 1 | 396 | 1 | 396 | 0 | 662 | 99 | BAC0041\|bcr\|sp\|P28246\|BCR_ECOLI |
| 17232_chromosome | bhsA/ycfR/com | *Phytobacter diazotrophicus* | Pd-PT1 | | COENKE_02236 | BAC0049\|bhsA/ycfR/comC\|sp\|P0AB40\|BHSA | 81.176 | 85 | 16 | 0 | 1 | 85 | 1 | 85 | 2,21E-31 | 141 | 100 | BAC0049\|bhsA/ycfR/comC\|sp\|P0AB40\|BHSA_ |
| 17232_chromosome | copA | *Phytobacter diazotrophicus* | Pd-PT1 | | COENKE_02588 | BAC0725\|copA\|sp\|Q59385\|COPA_ECOLI | 85.252 | 834 | 122 | 1 | 1 | 833 | 1 | 834 | 0 | 1394 | 100 | BAC0725\|copA\|sp\|Q59385\|COPA_ECOLI |
| 17232_chromosome | corA | *Phytobacter diazotrophicus* | Pd-PT1 | | COENKE_03036 | BAC0641\|corA\|sp\|P0A2R8\|CORA_SALTY | 95.253 | 316 | 15 | 0 | 1 | 316 | 1 | 316 | 0 | 616 | 100 | BAC0641\|corA\|sp\|P0A2R8\|CORA_SALTY |
| 17232_chromosome | corC | *Phytobacter diazotrophicus* | Pd-PT1 | | COENKE_02046 | BAC0088\|corC\|sp\|P0A2L3\|CORC_SALTY | 93.836 | 292 | 17 | 1 | 1 | 291 | 1 | 292 | 0 | 529 | 100 | BAC0088\|corC\|sp\|P0A2L3\|CORC_SALTY |
| 17232_chromosome | corD | *Phytobacter diazotrophicus* | Pd-PT1 | | COENKE_05299 | BAC0644\|corD\|sp\|Q56017\|APAG_SALTY | 84.8 | 125 | 19 | 0 | 1 | 125 | 1 | 125 | 2.34e-77 | 220 | 100 | BAC0644\|corD\|sp\|Q56017\|APAG_SALTY |
| 17232_chromosome | cpxA | *Phytobacter diazotrophicus* | Pd-PT1 | | COENKE_03114 | BAC0532\|cpxA\|tr\|C4WZK5\|C4WZK5_KLEPN | 94.53 | 457 | 25 | 0 | 1 | 457 | 1 | 457 | 0 | 822 | 100 | BAC0532\|cpxA\|tr\|C4WZK5\|C4WZK5_KLEPN |
| 17232_chromosome | cpxR | *Phytobacter diazotrophicus* | Pd-PT1 | | COENKE_03113 | BAC0533\|cpxR\|tr\|C4WZK6\|C4WZK6_KLEPN | 96.121 | 232 | 9 | 0 | 1 | 232 | 1 | 232 | 4.62e-155 | 425 | 100 | BAC0533\|cpxR\|tr\|C4WZK6\|C4WZK6_KLEPN |
| 17232_chromosome | cueR/ybbI | *Phytobacter diazotrophicus* | Pd-PT1 | | COENKE_02630 | BAC0105\|cueR/ybbI\|sp\|P0A9G4\|CUER_ECO | 84.328 | 134 | 21 | 0 | 1 | 134 | 1 | 134 | 2.71e-86 | 243 | 97 | BAC0105\|cueR/ybbI\|sp\|P0A9G4\|CUER_ECOL |
| 17232_chromosome | cutA | *Phytobacter diazotrophicus* | Pd-PT1 | | COENKE_01784 | BAC0113\|cutA\|sp\|P69488\|CUTA_ECOLI | 80.392 | 102 | 20 | 0 | 6 | 107 | 11 | 112 | 8.94e-61 | 177 | 95 | BAC0113\|cutA\|sp\|P69488\|CUTA_ECOLI |
| 17232_chromosome | cutE/lnt | *Phytobacter diazotrophicus* | Pd-PT1 | | COENKE_02045 | BAC0115\|cutE/lnt\|sp\|P23930\|LNT_ECOLI | 83.398 | 512 | 85 | 0 | 1 | 512 | 1 | 512 | 0 | 882 | 100 | BAC0115\|cutE/lnt\|sp\|P23930\|LNT_ECOLI |
| 17232_chromosome | dsbA | *Phytobacter diazotrophicus* | Pd-PT1 | | COENKE_03174 | BAC0136\|dsbA\|sp\|P0AEG4\|DSBA_ECOLI | 80.769 | 208 | 39 | 1 | 1 | 207 | 1 | 208 | 3,51E-114 | 360 | 100 | BAC0136\|dsbA\|sp\|P0AEG4\|DSBA_ECOLI |
| 17232_chromosome | dsbB | *Phytobacter diazotrophicus* | Pd-PT1 | | COENKE_02715 | BAC0137\|dsbB\|sp\|P0A6M2\|DSBB_ECOLI | 82.955 | 176 | 30 | 0 | 1 | 176 | 1 | 176 | 1.18e-112 | 313 | 100 | BAC0137\|dsbB\|sp\|P0A6M2\|DSBB_ECOLI |
| 17232_chromosome | dsbC | *Phytobacter diazotrophicus* | Pd-PT1 | | COENKE_03627 | BAC0138\|dsbC\|sp\|P0AEG6\|DSBC_ECOLI | 82.278 | 237 | 41 | 1 | 1 | 237 | 1 | 236 | 5,42E-135 | 412 | 100 | BAC0138\|dsbC\|sp\|P0AEG6\|DSBC_ECOLI |
| 17232_chromosome | emmdR | *Phytobacter diazotrophicus* | Pd-PT1 | | COENKE_05444 | BAC0146\|emmdR\|tr\|D5CJ69\|D5CJ69_ENTC | 89.542 | 459 | 48 | 0 | 1 | 459 | 1 | 459 | 0 | 825 | 99 | BAC0146\|emmdR\|tr\|D5CJ69\|D5CJ69_ENTCC |
| 17232_chromosome | emrA | *Phytobacter diazotrophicus* | Pd-PT1 | | COENKE_04037 | BAC0147\|emrA\|sp\|P27303\|EMRA_ECOLI | 83.077 | 390 | 66 | 0 | 1 | 390 | 1 | 390 | 0 | 659 | 100 | BAC0147\|emrA\|sp\|P27303\|EMRA_ECOLI |
| 17232_chromosome | emrB | *Phytobacter diazotrophicus* | Pd-PT1 | | COENKE_04036 | BAC0148\|emrB\|sp\|P0AEJ0\|EMRB_ECOLI | 94.024 | 502 | 30 | 0 | 1 | 502 | 1 | 502 | 0 | 939 | 98 | BAC0148\|emrB\|sp\|P0AEJ0\|EMRB_ECOLI |
| 17232_chromosome | emrD | *Phytobacter diazotrophicus* | Pd-PT1 | | COENKE_00676 | BAC0149\|emrD\|sp\|P31442\|EMRD_ECOLI | 82.308 | 390 | 69 | 0 | 1 | 390 | 1 | 390 | 0 | 566 | 94 | BAC0149\|emrD\|sp\|P31442\|EMRD_ECOLI |
| 17232_chromosome | emrR | *Phytobacter diazotrophicus* | Pd-PT1 | | COENKE_04038 | BAC0559\|emrR\|sp\|P0ACR9\|MPRA_ECOLI | 91.429 | 175 | 15 | 0 | 1 | 175 | 1 | 175 | 1,52E-105 | 335 | 99 | BAC0559\|emrR\|sp\|P0ACR9\|MPRA_ECOLI |
| 17232_chromosome | fabI | *Phytobacter diazotrophicus* | Pd-PT1 | | COENKE_00524 | BAC0156\|fabI\|sp\|P0AEK4\|FABI_ECOLI | 93.893 | 262 | 16 | 0 | 1 | 262 | 1 | 262 | 0 | 510 | 100 | BAC0156\|fabI\|sp\|P0AEK4\|FABI_ECOLI |
| 17232_chromosome | fieF/yiip | *Phytobacter diazotrophicus* | Pd-PT1 | | COENKE_03111 | BAC0167\|fieF/yiip\|sp\|P69380\|FIEF_ECOLI | 88.356 | 292 | 34 | 0 | 1 | 292 | 1 | 292 | 0 | 516 | 99 | BAC0167\|fieF/yiip\|sp\|P69380\|FIEF_ECOLI |
| 17232_chromosome | glpF | *Phytobacter diazotrophicus* | Pd-PT1 | | COENKE_03098 | BAC0181\|glpF\|sp\|P0AER0\|GLPF_ECOLI | 89.362 | 282 | 29 | 1 | 1 | 282 | 1 | 281 | 0 | 515 | 100 | BAC0181\|glpF\|sp\|P0AER0\|GLPF_ECOLI |
| 17232_chromosome | ibpA | *Phytobacter diazotrophicus* | Pd-PT1 | | COENKE_00686 | BAC0194\|ibpA\|sp\|P0C054\|IBPA_ECOLI | 94.161 | 137 | 8 | 0 | 1 | 137 | 1 | 137 | 9,34E-80 | 265 | 100 | BAC0194\|ibpA\|sp\|P0C054\|IBPA_ECOLI |
| 17232_chromosome | ibpB | *Phytobacter diazotrophicus* | Pd-PT1 | | COENKE_00685 | BAC0195\|ibpB\|sp\|P0C058\|IBPB_ECOLI | 80.986 | 142 | 27 | 0 | 1 | 142 | 1 | 142 | 2,54E-70 | 244 | 100 | BAC0195\|ibpB\|sp\|P0C058\|IBPB_ECOLI |
| 17232_chromosome | iclR | *Phytobacter diazotrophicus* | Pd-PT1 | | COENKE_04931 | BAC0196\|iclR\|sp\|P16528\|ICLR_ECOLI | 87.591 | 274 | 34 | 0 | 1 | 274 | 1 | 274 | 0 | 497 | 99 | BAC0196\|iclR\|sp\|P16528\|ICLR_ECOLI |
| 17232_chromosome | kexD | *Phytobacter diazotrophicus* | Pd-PT1 | | COENKE_00752 | BAC0492\|kexD\|tr\|A6TA71\|A6TA71_KLEP7 | 85.921 | 1037 | 146 | 0 | 1 | 1037 | 1 | 1037 | 0 | 1835 | 99 | BAC0492\|kexD\|tr\|A6TA71\|A6TA71_KLEP7 |
| 17232_chromosome | kpnE | *Phytobacter diazotrophicus* | Pd-PT1 | | COENKE_00634 | BAC0476\|kpnE\|tr\|C4X7Z3\|C4X7Z3_KLEPN | 81.667 | 120 | 22 | 0 | 1 | 120 | 1 | 120 | 1.63e-65 | 189 | 100 | BAC0476\|kpnE\|tr\|C4X7Z3\|C4X7Z3_KLEPN |
| 17232_chromosome | kpnF | *Phytobacter diazotrophicus* | Pd-PT1 | | COENKE_00635 | BAC0477\|kpnF\|tr\|C4X7Z4\|C4X7Z4_KLEPN | 83.486 | 109 | 18 | 0 | 1 | 109 | 1 | 109 | 6.4e-63 | 182 | 100 | BAC0477\|kpnF\|tr\|C4X7Z4\|C4X7Z4_KLEPN |
| 17232_chromosome | kpnO | *Phytobacter diazotrophicus* | Pd-PT1 | | COENKE_04489 | BAC0529\|kpnO\|tr\|C4XBC3\|C4XBC3_KLEPN | 82.133 | 375 | 55 | 3 | 1 | 373 | 1 | 365 | 0 | 605 | 100 | BAC0529\|kpnO\|tr\|C4XBC3\|C4XBC3_KLEPN |
| 17232_chromosome | marA | *Phytobacter diazotrophicus* | Pd-PT1 | | COENKE_04624 | BAC0560\|marA\|sp\|P0ACH5\|MARA_ECOLI | 92.126 | 127 | 10 | 0 | 1 | 127 | 1 | 127 | 2,63E-71 | 245 | 100 | BAC0560\|marA\|sp\|P0ACH5\|MARA_ECOLI |
| 17232_chromosome | marR | *Phytobacter diazotrophicus* | Pd-PT1 | | COENKE_04623 | BAC0561\|marR\|sp\|P27245\|MARR_ECOLI | 86.806 | 144 | 19 | 0 | 11 | 154 | 1 | 144 | 8.17e-94 | 263 | 94 | BAC0561\|marR\|sp\|P27245\|MARR_ECOLI |
| 17232_chromosome | mdfA/cmr | *Phytobacter diazotrophicus* | Pd-PT1 | | COENKE_01678 | BAC0208\|mdfA/cmr\|sp\|P0AEY8\|MDFA_ECO | 87.286 | 409 | 52 | 0 | 1 | 409 | 1 | 409 | 0 | 716 | 99 | BAC0208\|mdfA/cmr\|sp\|P0AEY8\|MDFA_ECOL |
| 17232_chromosome | mdtB/yegN | *Phytobacter diazotrophicus* | Pd-PT1 | | COENKE_01068 | BAC0211\|mdtB/yegN\|sp\|P76398\|MDTB_ECO | 90.192 | 1040 | 102 | 0 | 1 | 1040 | 1 | 1040 | 0 | 1837 | 100 | BAC0211\|mdtB/yegN\|sp\|P76398\|MDTB_ECOL |
| 17232_chromosome | mdtC/yegO | *Phytobacter diazotrophicus* | Pd-PT1 | | COENKE_01069 | BAC0212\|mdtC/yegO\|sp\|P76399\|MDTC_ECO | 89.561 | 1025 | 107 | 0 | 1 | 1025 | 1 | 1025 | 0 | 1819 | 100 | BAC0212\|mdtC/yegO\|sp\|P76399\|MDTC_ECO |
| 17232_chromosome | mdtG/yceE | *Phytobacter diazotrophicus* | Pd-PT1 | | COENKE_02173 | BAC0215\|mdtG/yceE\|sp\|P25744\|MDTG_ECO | 83.168 | 404 | 68 | 0 | 2 | 405 | 5 | 408 | 0 | 660 | 99 | BAC0215\|mdtG/yceE\|sp\|P25744\|MDTG_ECO |
| 17232_chromosome | mdtK/ydhE | *Phytobacter diazotrophicus* | Pd-PT1 | | COENKE_00854 | BAC0218\|mdtK/ydhE\|sp\|P37340\|MDTK_ECO | 89.278 | 457 | 49 | 0 | 1 | 457 | 1 | 457 | 0 | 814 | 100 | BAC0218\|mdtK/ydhE\|sp\|P37340\|MDTK_ECOL |
| 17232_chromosome | mgtA | *Phytobacter diazotrophicus* | Pd-PT1 | | COENKE_02967 | BAC0087\|mgtA\|sp\|P0ABB8\|ATMA_ECOLI | 85.128 | 901 | 131 | 1 | 1 | 901 | 1 | 898 | 0 | 1600 | 100 | BAC0087\|mgtA\|sp\|P0ABB8\|ATMA_ECOLI |
| 17232_chromosome | mntH/yfeP | *Phytobacter diazotrophicus* | Pd-PT1 | | COENKE_02088 | BAC0251\|mntH/yfeP\|sp\|P0A769\|MNTH_ECO | 90.291 | 412 | 40 | 0 | 1 | 412 | 1 | 412 | 0 | 731 | 100 | BAC0251\|mntH/yfeP\|sp\|P0A769\|MNTH_ECOL |
| 17232_chromosome | mntP/yebN | *Phytobacter diazotrophicus* | Pd-PT1 | | COENKE_01295 | BAC0252\|mntP/yebN\|sp\|P76264\|MNTP_ECO | 82.796 | 186 | 32 | 0 | 1 | 186 | 1 | 186 | 2.72e-113 | 316 | 99 | BAC0252\|mntP/yebN\|sp\|P76264\|MNTP_ECO |
| 17232_chromosome | mntR | *Phytobacter diazotrophicus* | Pd-PT1 | | COENKE_01562 | BAC0253\|mntR\|sp\|P0A9F1\|MNTR_ECOLI | 89.542 | 153 | 15 | 1 | 1 | 152 | 1 | 153 | 6,73E-81 | 269 | 97 | BAC0253\|mntR\|sp\|P0A9F1\|MNTR_ECOLI |
| 17232_chromosome | modA | *Phytobacter diazotrophicus* | Pd-PT1 | | COENKE_01504 | BAC0609\|modA\|sp\|P37329\|MODA_ECOLI | 83.529 | 255 | 42 | 0 | 1 | 255 | 1 | 255 | 6.3e-160 | 439 | 99 | BAC0609\|modA\|sp\|P37329\|MODA_ECOLI |
| 17232_chromosome | modB | *Phytobacter diazotrophicus* | Pd-PT1 | | COENKE_01505 | BAC0610\|modB\|sp\|P0AF01\|MODB_ECOLI | 91.703 | 229 | 19 | 0 | 1 | 229 | 1 | 229 | 1.23e-140 | 388 | 100 | BAC0610\|modB\|sp\|P0AF01\|MODB_ECOLI |
| 17232_chromosome | modC | *Phytobacter diazotrophicus* | Pd-PT1 | | COENKE_01506 | BAC0611\|modC\|sp\|P09833\|MODC_ECOLI | 85.795 | 352 | 50 | 0 | 1 | 352 | 1 | 352 | 0 | 583 | 100 | BAC0611\|modC\|sp\|P09833\|MODC_ECOLI |
| 17232_chromosome | modE | *Phytobacter diazotrophicus* | Pd-PT1 | | COENKE_01501 | BAC0608\|modE\|sp\|P0A9G8\|MODE_ECOLI | 82.061 | 262 | 47 | 0 | 1 | 262 | 1 | 262 | 1.69e-141 | 393 | 100 | BAC0608\|modE\|sp\|P0A9G8\|MODE_ECOLI |
| 17232_chromosome | nfsA | *Phytobacter diazotrophicus* | Pd-PT1 | | COENKE_01694 | BAC0540\|nfsA\|sp\|P17117\|NFSA_ECOLI | 81.667 | 240 | 44 | 0 | 1 | 240 | 1 | 240 | 3,13E-128 | 398 | 100 | BAC0540\|nfsA\|sp\|P17117\|NFSA_ECOLI |
| 17232_chromosome | nikA | *Phytobacter diazotrophicus* | Pd-PT1 | | COENKE_00404 | BAC0270\|nikA\|sp\|P33590\|NIKA_ECOLI | 80.88 | 523 | 100 | 0 | 1 | 523 | 2 | 524 | 0 | 899 | 100 | BAC0270\|nikA\|sp\|P33590\|NIKA_ECOLI |

| | | | | | | | | | | | | | | | | | | |
|---|---|---|---|---|---|---|---|---|---|---|---|---|---|---|---|---|---|---|
| 17232_chromosome | nikB | *Phytobacter diazotrophicus* | Pd-PT1 | | COENKE_00403 | BAC0271\|nikB\|sp\|P33591\|NIKB_ECOLI | 84.076 | 314 | 50 | 0 | 1 | 314 | 1 | 314 | 0 | 548 | 100 | BAC0271\|nikB\|sp\|P33591\|NIKB_ECOLI |
| 17232_chromosome | nikC | *Phytobacter diazotrophicus* | Pd-PT1 | | COENKE_00402 | BAC0272\|nikC\|sp\|P0AFA9\|NIKC_ECOLI | 84.477 | 277 | 43 | 0 | 1 | 277 | 1 | 277 | 5.59e-163 | 449 | 100 | BAC0272\|nikC\|sp\|P0AFA9\|NIKC_ECOLI |
| 17232_chromosome | nikR | *Phytobacter diazotrophicus* | Pd-PT1 | | COENKE_00399 | BAC0275\|nikR\|sp\|P0A6Z6\|NIKR_ECOLI | 81.818 | 132 | 24 | 0 | 1 | 132 | 1 | 132 | 2.55e-68 | 198 | 89 | BAC0275\|nikR\|sp\|P0A6Z6\|NIKR_ECOLI |
| 17232_chromosome | oqxA | *Phytobacter diazotrophicus* | Pd-PT1 | | COENKE_04025 | BAC0294\|oqxA\|tr\|Q69HW3\|Q69HW3_ECOL[illegible] | 90.537 | 391 | 37 | 0 | 1 | 391 | 1 | 391 | 0 | 684 | 100 | BAC0294\|oqxA\|tr\|Q69HW3\|Q69HW3_ECOLX |
| 17232_chromosome | oqxB | *Phytobacter diazotrophicus* | Pd-PT1 | | COENKE_04024 | BAC0295\|oqxB\|tr\|Q69HW2\|Q69HW2_ECOL[illegible] | 96.952 | 1050 | 32 | 0 | 1 | 1050 | 1 | 1050 | 0 | 2056 | 100 | BAC0295\|oqxB\|tr\|Q69HW2\|Q69HW2_ECOLX |
| 17232_chromosome | ostA/lptD | *Phytobacter diazotrophicus* | Pd-PT1 | | COENKE_05295 | BAC0296\|ostA/lptD\|sp\|P31554\|LPTD_ECOLI | 82.398 | 784 | 134 | 3 | 9 | 788 | 1 | 784 | 0 | 1366 | 99 | BAC0296\|ostA/lptD\|sp\|P31554\|LPTD_ECOLI |
| 17232_chromosome | oxyRkp | *Phytobacter diazotrophicus* | Pd-PT1 | | COENKE_03061 | BAC0536\|oxyRkp\|tr\|C4WZN6\|C4WZN6_KLE | 97.705 | 305 | 7 | 0 | 1 | 305 | 1 | 305 | 0 | 611 | 100 | BAC0536\|oxyRkp\|tr\|C4WZN6\|C4WZN6_KLE[illegible] |
| 17232_chromosome | pcoA | *Phytobacter diazotrophicus* | Pd-PT1 | | COENKE_00150 | BAC0303\|pcoA\|sp\|Q47452\|PCOA_ECOLX | 100 | 605 | 0 | 0 | 1 | 605 | 1 | 605 | 0 | 1255 | 100 | BAC0303\|pcoA\|sp\|Q47452\|PCOA_ECOLX |
| 17232_chromosome | pcoB | *Phytobacter diazotrophicus* | Pd-PT1 | | COENKE_00149 | BAC0304\|pcoB\|sp\|Q47453\|PCOB_ECOLX | 100 | 296 | 0 | 0 | 3 | 298 | 1 | 296 | 0 | 609 | 99 | BAC0304\|pcoB\|sp\|Q47453\|PCOB_ECOLX |
| 17232_chromosome | pcoC | *Phytobacter diazotrophicus* | Pd-PT1 | | COENKE_00148 | BAC0305\|pcoC\|sp\|Q47454\|PCOC_ECOLX | 100 | 126 | 0 | 0 | 1 | 126 | 1 | 126 | 1,04E-75 | 256 | 100 | BAC0305\|pcoC\|sp\|Q47454\|PCOC_ECOLX |
| 17232_chromosome | pcoD | *Phytobacter diazotrophicus* | Pd-PT1 | | COENKE_00147 | BAC0306\|pcoD\|sp\|Q47455\|PCOD_ECOLX | 99.676 | 309 | 1 | 0 | 1 | 309 | 1 | 309 | 0 | 611 | 100 | BAC0306\|pcoD\|sp\|Q47455\|PCOD_ECOLX |
| 17232_chromosome | pcoE | *Phytobacter diazotrophicus* | Pd-PT1 | | COENKE_00144 | BAC0307\|pcoE\|sp\|Q47459\|PCOE_ECOLX | 90.972 | 144 | 13 | 0 | 1 | 144 | 1 | 144 | 1.94e-83 | 237 | 100 | BAC0307\|pcoE\|sp\|Q47459\|PCOE_ECOLX |
| 17232_chromosome | pcoR | *Phytobacter diazotrophicus* | Pd-PT1 | | COENKE_00146 | BAC0308\|pcoR\|sp\|Q47456\|PCOR_ECOLX | 99.558 | 226 | 1 | 0 | 1 | 226 | 1 | 226 | 4.31e-167 | 455 | 100 | BAC0308\|pcoR\|sp\|Q47456\|PCOR_ECOLX |
| 17232_chromosome | pcoS | *Phytobacter diazotrophicus* | Pd-PT1 | | COENKE_00145 | BAC0309\|pcoS\|sp\|Q47457\|PCOS_ECOLX | 98.712 | 466 | 6 | 0 | 1 | 466 | 1 | 466 | 0 | 945 | 100 | BAC0309\|pcoS\|sp\|Q47457\|PCOS_ECOLX |
| 17232_chromosome | phoB | *Phytobacter diazotrophicus* | Pd-PT1 | | COENKE_02254 | BAC0530\|phoB\|tr\|C4X6T6\|C4X6T6_KLEPN | 90.991 | 222 | 20 | 0 | 1 | 222 | 15 | 236 | 3,26E-136 | 417 | 99 | BAC0530\|phoB\|tr\|C4X6T6\|C4X6T6_KLEPN |
| 17232_chromosome | phoR | *Phytobacter diazotrophicus* | Pd-PT1 | | COENKE_02253 | BAC0531\|phoR\|tr\|C4X6T5\|C4X6T5_KLEPN | 81.59 | 478 | 87 | 1 | 1 | 477 | 5 | 482 | 0 | 827 | 99 | BAC0531\|phoR\|tr\|C4X6T5\|C4X6T5_KLEPN |
| 17232_chromosome | pitA | *Phytobacter diazotrophicus* | Pd-PT1 | | COENKE_03298 | BAC0312\|pitA\|sp\|P0AFJ7\|PITA_ECOLI | 85.972 | 499 | 69 | 1 | 1 | 498 | 1 | 499 | 0 | 845 | 100 | BAC0312\|pitA\|sp\|P0AFJ7\|PITA_ECOLI |
| 17232_chromosome | pstA | *Phytobacter diazotrophicus* | Pd-PT1 | | COENKE_00716 | BAC0315\|pstA\|sp\|P07654\|PSTA_ECOLI | 91.525 | 295 | 25 | 0 | 1 | 295 | 1 | 295 | 0 | 544 | 100 | BAC0315\|pstA\|sp\|P07654\|PSTA_ECOLI |
| 17232_chromosome | pstB | *Phytobacter diazotrophicus* | Pd-PT1 | | COENKE_00715 | BAC0316\|pstB\|sp\|P0AAH0\|PSTB_ECOLI | 97.276 | 257 | 7 | 0 | 1 | 257 | 1 | 257 | 0 | 526 | 100 | BAC0316\|pstB\|sp\|P0AAH0\|PSTB_ECOLI |
| 17232_chromosome | pstC | *Phytobacter diazotrophicus* | Pd-PT1 | | COENKE_00717 | BAC0317\|pstC\|sp\|P0AGH8\|PSTC_ECOLI | 94.984 | 319 | 16 | 0 | 1 | 319 | 1 | 319 | 0 | 594 | 100 | BAC0317\|pstC\|sp\|P0AGH8\|PSTC_ECOLI |
| 17232_chromosome | pstS | *Phytobacter diazotrophicus* | Pd-PT1 | | COENKE_00718 | BAC0318\|pstS\|sp\|P0AG82\|PSTS_ECOLI | 87.861 | 346 | 42 | 0 | 1 | 346 | 1 | 346 | 0 | 602 | 100 | BAC0318\|pstS\|sp\|P0AG82\|PSTS_ECOLI |
| 17232_chromosome | rcnR/yohL | *Phytobacter diazotrophicus* | Pd-PT1 | | COENKE_02467 | BAC0332\|rcnR/yohL\|sp\|P64530\|RCNR_EC[illegible] | 87.778 | 90 | 11 | 0 | 1 | 90 | 1 | 90 | 2,23E-39 | 161 | 100 | BAC0332\|rcnR/yohL\|sp\|P64530\|RCNR_ECOL |
| 17232_chromosome | robA | *Phytobacter diazotrophicus* | Pd-PT1 | | COENKE_05371 | BAC0334\|robA\|sp\|P0ACI0\|ROB_ECOLI | 81.315 | 289 | 54 | 0 | 1 | 289 | 1 | 289 | 2,26E-164 | 494 | 100 | BAC0334\|robA\|sp\|P0ACI0\|ROB_ECOLI |
| 17232_chromosome | rpoS | *Phytobacter diazotrophicus* | Pd-PT1 | | COENKE_04722 | BAC0335\|rpoS\|sp\|P35540\|RPOS_SHIFL | 98.788 | 330 | 4 | 0 | 1 | 330 | 1 | 330 | 0 | 652 | 100 | BAC0335\|rpoS\|sp\|P35540\|RPOS_SHIFL |
| 17232_chromosome | silA | *Phytobacter diazotrophicus* | Pd-PT1 | | COENKE_00157 | BAC0341\|silA\|sp\|Q9ZHC9\|SILA_SALTM | 99.332 | 1048 | 7 | 0 | 1 | 1048 | 1 | 1048 | 0 | 2106 | 100 | BAC0341\|silA\|sp\|Q9ZHC9\|SILA_SALTM |
| 17232_chromosome | silB | *Phytobacter diazotrophicus* | Pd-PT1 | | COENKE_00158 | BAC0342\|silB\|sp\|Q9ZHD0\|SILB_SALTM | 96.279 | 430 | 16 | 0 | 1 | 430 | 1 | 430 | 0 | 858 | 100 | BAC0342\|silB\|sp\|Q9ZHD0\|SILB_SALTM |
| 17232_chromosome | silC | *Phytobacter diazotrophicus* | Pd-PT1 | | COENKE_00160 | BAC0343\|silC\|sp\|Q9ZHD2\|SILC_SALTM | 96.746 | 461 | 15 | 0 | 1 | 461 | 1 | 461 | 0 | 908 | 100 | BAC0343\|silC\|sp\|Q9ZHD2\|SILC_SALTM |
| 17232_chromosome | silE | *Phytobacter diazotrophicus* | Pd-PT1 | | COENKE_00163 | BAC0344\|silE\|sp\|Q9Z4N3\|SILE_SALTM | 80.42 | 143 | 28 | 0 | 1 | 143 | 1 | 143 | 1.19e-84 | 239 | 100 | BAC0344\|silE\|sp\|Q9Z4N3\|SILE_SALTM |
| 17232_chromosome | silF | *Phytobacter diazotrophicus* | Pd-PT1 | | COENKE_00159 | tr\|R4WBT7\|R4WBT7_KLEPN | 97.436 | 117 | 3 | 0 | 1 | 117 | 1 | 117 | 1.37e-82 | 232 | 100 | tr\|R4WBT7\|R4WBT7_KLEPN |
| 17232_chromosome | silP | *Phytobacter diazotrophicus* | Pd-PT1 | | COENKE_00155 | BAC0346\|silP\|sp\|Q9ZHC7\|SILP_SALTM | 98.157 | 814 | 14 | 1 | 1 | 813 | 11 | 824 | 0 | 1625 | 100 | BAC0346\|silP\|sp\|Q9ZHC7\|SILP_SALTM |
| 17232_chromosome | silR | *Phytobacter diazotrophicus* | Pd-PT1 | | COENKE_00161 | BAC0347\|silR\|sp\|Q9ZHD3\|SILR_SALTM | 92.982 | 228 | 14 | 2 | 1 | 226 | 1 | 228 | 1,07E-136 | 419 | 100 | BAC0347\|silR\|sp\|Q9ZHD3\|SILR_SALTM |
| 17232_chromosome | silS | *Phytobacter diazotrophicus* | Pd-PT1 | | COENKE_00162 | BAC0348\|silS\|sp\|Q9ZHD4\|SILS_SALTM | 92.713 | 494 | 32 | 3 | 1 | 490 | 1 | 494 | 0 | 922 | 99 | BAC0348\|silS\|sp\|Q9ZHD4\|SILS_SALTM |
| 17232_chromosome | smdA | *Phytobacter diazotrophicus* | Pd-PT1 | | COENKE_03734 | BAC0353\|smdA\|tr\|A7VN01\|A7VN01_SERMA | 81.261 | 587 | 110 | 0 | 1 | 587 | 1 | 587 | 0 | 951 | 100 | BAC0353\|smdA\|tr\|A7VN01\|A7VN01_SERMA |
| 17232_chromosome | sodA | *Phytobacter diazotrophicus* | Pd-PT1 | | COENKE_03118 | BAC0368\|sodA\|sp\|P00448\|SODM_ECOLI | 97.087 | 206 | 6 | 0 | 1 | 206 | 1 | 206 | 1,32E-136 | 417 | 100 | BAC0368\|sodA\|sp\|P00448\|SODM_ECOLI |
| 17232_chromosome | sodB | *Phytobacter diazotrophicus* | Pd-PT1 | | COENKE_00843 | BAC0707\|sodB\|sp\|P0AGD3\|SODF_ECOLI | 90.674 | 193 | 18 | 0 | 1 | 193 | 1 | 193 | 2,05E-117 | 367 | 100 | BAC0707\|sodB\|sp\|P0AGD3\|SODF_ECOLI |
| 17232_chromosome | soxR | *Phytobacter diazotrophicus* | Pd-PT1 | | COENKE_04869 | BAC0370\|soxR\|sp\|P0ACS2\|SOXR_ECOLI | 88.816 | 152 | 17 | 0 | 1 | 152 | 1 | 152 | 7,89E-86 | 281 | 100 | BAC0370\|soxR\|sp\|P0ACS2\|SOXR_ECOLI |
| 17232_chromosome | soxS | *Phytobacter diazotrophicus* | Pd-PT1 | | COENKE_04870 | BAC0371\|soxS\|sp\|P0A9E2\|SOXS_ECOLI | 90.476 | 105 | 10 | 0 | 1 | 105 | 1 | 105 | 3.8e-69 | 197 | 98 | BAC0371\|soxS\|sp\|P0A9E2\|SOXS_ECOLI |
| 17232_chromosome | sugE | *Phytobacter diazotrophicus* | Pd-PT1 | | COENKE_01769 | BAC0378\|sugE\|sp\|P69937\|SUGE_ECOLI | 87.5 | 104 | 13 | 0 | 1 | 104 | 1 | 104 | 3.32e-59 | 172 | 99 | BAC0378\|sugE\|sp\|P69937\|SUGE_ECOLI |
| 17232_chromosome | tolC | *Phytobacter diazotrophicus* | Pd-PT1 | | COENKE_03383 | BAC0393\|tolC\|sp\|P02930\|TOLC_ECOLI | 86.57 | 484 | 61 | 2 | 1 | 480 | 1 | 484 | 0 | 825 | 99 | BAC0393\|tolC\|sp\|P02930\|TOLC_ECOLI |
| 17232_chromosome | ychH | *Phytobacter diazotrophicus* | Pd-PT1 | | COENKE_04801 | BAC0434\|ychH\|sp\|P0AB49\|YCHH_ECOLI | 88.043 | 92 | 10 | 1 | 1 | 91 | 1 | 92 | 9,57E-32 | 140 | 100 | BAC0434\|ychH\|sp\|P0AB49\|YCHH_ECOLI |
| 17232_chromosome | yieF | *Phytobacter diazotrophicus* | Pd-PT1 | | COENKE_00708 | BAC0541\|yieF\|sp\|P0AGE6\|YIEF_ECOLI | 86.631 | 187 | 25 | 0 | 1 | 187 | 1 | 187 | 2.32e-122 | 338 | 99 | BAC0541\|yieF\|sp\|P0AGE6\|YIEF_ECOLI |
| 17232_chromosome | zntR/yhdM | *Phytobacter diazotrophicus* | Pd-PT1 | | COENKE_01465 | BAC0462\|zntR/yhdM\|sp\|P0ACS5\|ZNTR_EC[illegible] | 86.861 | 137 | 18 | 0 | 1 | 137 | 1 | 137 | 9.85e-90 | 252 | 99 | BAC0462\|zntR/yhdM\|sp\|P0ACS5\|ZNTR_ECO |
| 17232_chromosome | znuB/yebI | *Phytobacter diazotrophicus* | Pd-PT1 | | COENKE_01250 | BAC0464\|znuB/yebI\|sp\|P39832\|ZNUB_ECO[illegible] | 93.103 | 261 | 18 | 0 | 1 | 261 | 1 | 261 | 2,35E-158 | 476 | 100 | BAC0464\|znuB/yebI\|sp\|P39832\|ZNUB_ECOLI |
| 17232_chromosome | znuC/yebM | *Phytobacter diazotrophicus* | Pd-PT1 | | COENKE_01251 | BAC0465\|znuC/yebM\|sp\|P0A9X1\|ZNUC_EC | 88 | 250 | 30 | 0 | 1 | 250 | 1 | 250 | 2,53E-148 | 450 | 99 | BAC0465\|znuC/yebM\|sp\|P0A9X1\|ZNUC_EC[illegible] |
| 17232_chromosome | zraR/hydH | *Phytobacter diazotrophicus* | Pd-PT1 | | COENKE_01346 | BAC0467\|zraR/hydH\|sp\|P14375\|ZRAR_EC[illegible] | 83.296 | 443 | 72 | 1 | 1 | 443 | 1 | 441 | 0 | 745 | 100 | BAC0467\|zraR/hydH\|sp\|P14375\|ZRAR_ECOL |
| 17232_chromosome | zupT/ygiE | *Phytobacter diazotrophicus* | Pd-PT1 | | COENKE_03387 | BAC0469\|zupT/ygiE\|sp\|P0A8H3\|ZUPT_ECO | 88.803 | 259 | 27 | 1 | 1 | 259 | 1 | 257 | 9,00E-142 | 431 | 100 | BAC0469\|zupT/ygiE\|sp\|P0A8H3\|ZUPT_ECOL |
| 17232_chromosome | zur/yjbK | *Phytobacter diazotrophicus* | Pd-PT1 | | COENKE_04890 | BAC0470\|zur/yjbK\|sp\|P0AC51\|ZUR_ECOLI | 88.304 | 171 | 20 | 0 | 1 | 171 | 1 | 171 | 2.17e-114 | 317 | 100 | BAC0470\|zur/yjbK\|sp\|P0AC51\|ZUR_ECOLI |
| 17444_plasmid_0 | arsA | *Phytobacter ursingii* | Pu-PT2 | 4 | GKPONK_0114 | BAC0030\|arsA\|sp\|P52145\|ARSA2_ECOLX | 98.971 | 583 | 6 | 0 | 1 | 583 | 1 | 583 | 0 | 1177 | 100 | BAC0030\|arsA\|sp\|P52145\|ARSA2_ECOLX |
| 17444_plasmid_0 | arsB | *Phytobacter ursingii* | Pu-PT2 | 4 | GKPONK_0023 | BAC0576\|arsB\|sp\|P52146\|ARSB2_ECOLX | 98.995 | 199 | 2 | 0 | 1 | 199 | 231 | 429 | 3.78e-137 | 385 | 100 | BAC0576\|arsB\|sp\|P52146\|ARSB2_ECOLX |
| 17444_plasmid_0 | arsC | *Phytobacter ursingii* | Pu-PT2 | 4 | GKPONK_0022 | BAC0583\|arsC\|sp\|P52147\|ARSC2_ECOLX | 99.291 | 141 | 1 | 0 | 1 | 141 | 1 | 141 | 1.43e-102 | 285 | 100 | BAC0583\|arsC\|sp\|P52147\|ARSC2_ECOLX |
| 17444_plasmid_0 | arsD | *Phytobacter ursingii* | Pu-PT2 | 4 | GKPONK_0115 | BAC0587\|arsD\|sp\|P52148\|ARSD2_ECOLX | 98.333 | 120 | 2 | 0 | 1 | 120 | 1 | 120 | 1,76E-71 | 245 | 100 | BAC0587\|arsD\|sp\|P52148\|ARSD2_ECOLX |
| 17444_plasmid_0 | arsR | *Phytobacter ursingii* | Pu-PT2 | 4 | GKPONK_0116 | BAC0591\|arsR\|sp\|P52144\|ARSR2_ECOLX | 100 | 117 | 0 | 0 | 1 | 117 | 1 | 117 | 2.09e-84 | 237 | 100 | BAC0591\|arsR\|sp\|P52144\|ARSR2_ECOLX |
| 17444_plasmid_0 | chrA | *Phytobacter ursingii* | Pu-PT2 | 4 | GKPONK_0154 | tr\|A0ABN6LZT4\|A0ABN6LZT4_9ENTR | 100 | 459 | 0 | 0 | 1 | 459 | 1 | 459 | 0 | 901 | 100 | tr\|A0ABN6LZT4\|A0ABN6LZT4_9ENTR |
| 17444_plasmid_0 | chrB | *Phytobacter ursingii* | Pu-PT2 | 4 | GKPONK_0155 | tr\|A0ABN6LZX9\|A0ABN6LZX9_9ENTR | 100 | 325 | 0 | 0 | 1 | 325 | 1 | 325 | 0 | 665 | 100 | tr\|A0ABN6LZX9\|A0ABN6LZX9_9ENTR |
| 17444_plasmid_0 | merA | *Phytobacter ursingii* | Pu-PT2 | 4 | GKPONK_0013 | sp\|Q51772\|MERA_PSEFL | 99.635 | 548 | 2 | 0 | 1 | 548 | 1 | 548 | 0 | 1105 | 100 | sp\|Q51772\|MERA_PSEFL |
| 17444_plasmid_0 | merD | *Phytobacter ursingii* | Pu-PT2 | 4 | GKPONK_0014 | BAC0666\|merD\|tr\|O66018\|O66018_PSEST | 98.347 | 121 | 2 | 0 | 1 | 121 | 1 | 121 | 8.27e-83 | 233 | 100 | BAC0666\|merD\|tr\|O66018\|O66018_PSEST |
| 17444_plasmid_0 | merE | *Phytobacter ursingii* | Pu-PT2 | 4 | GKPONK_0015 | BAC0672\|merE\|tr\|Q79BE4\|Q79BE4_PSEST | 100 | 78 | 0 | 0 | 1 | 78 | 1 | 78 | 3,10E-38 | 157 | 100 | BAC0672\|merE\|tr\|Q79BE4\|Q79BE4_PSEST |
| 17444_plasmid_0 | merF | *Phytobacter ursingii* | Pu-PT2 | 4 | GKPONK_0012 | BAC0228\|merF\|tr\|Q2QCN0\|Q2QCN0_9PSE[illegible] | 100 | 81 | 0 | 0 | 1 | 81 | 1 | 81 | 8,24E-40 | 159 | 100 | BAC0228\|merF\|tr\|Q2QCN0\|Q2QCN0_9PSED |
| 17444_plasmid_0 | merP | *Phytobacter ursingii* | Pu-PT2 | 4 | GKPONK_0011 | sp\|Q51770\|MERP_PSEFL | 100 | 91 | 0 | 0 | 1 | 91 | 1 | 91 | 4.01e-62 | 179 | 100 | sp\|Q51770\|MERP_PSEFL |
| 17444_plasmid_0 | merR2 | *Phytobacter ursingii* | Pu-PT2 | 4 | GKPONK_0009 | BAC0688\|merR2\|tr\|Q79B70\|Q79B70_PSEST | 94.444 | 144 | 8 | 0 | 1 | 144 | 1 | 144 | 1,18E-85 | 283 | 100 | BAC0688\|merR2\|tr\|Q79B70\|Q79B70_PSEST |
| 17444_plasmid_0 | merT | *Phytobacter ursingii* | Pu-PT2 | 4 | GKPONK_0010 | sp\|Q51769\|MERT_PSEFL | 99.138 | 116 | 1 | 0 | 1 | 116 | 1 | 116 | 4,95E-63 | 223 | 100 | sp\|Q51769\|MERT_PSEFL |
| 17444_plasmid_0 | ncrA | *Phytobacter ursingii* | Pu-PT2 | 4 | GKPONK_0159 | BAC0263\|ncrA\|tr\|Q06VT3\|Q06VT3_9BACT | 100 | 432 | 0 | 0 | 1 | 432 | 1 | 432 | 0 | 865 | 100 | BAC0263\|ncrA\|tr\|Q06VT3\|Q06VT3_9BACT |
| 17444_plasmid_0 | ncrB | *Phytobacter ursingii* | Pu-PT2 | 4 | GKPONK_0160 | BAC0264\|ncrB\|tr\|Q06VT2\|Q06VT2_9BACT | 100 | 89 | 0 | 0 | 1 | 89 | 1 | 89 | 1.15e-61 | 177 | 100 | BAC0264\|ncrB\|tr\|Q06VT2\|Q06VT2_9BACT |
| 17444_plasmid_0 | ncrC | *Phytobacter ursingii* | Pu-PT2 | 4 | GKPONK_0161 | BAC0265\|ncrC\|tr\|D5CKG5\|D5CKG5_ENTCC | 100 | 376 | 0 | 0 | 1 | 376 | 1 | 376 | 0 | 768 | 100 | BAC0265\|ncrC\|tr\|D5CKG5\|D5CKG5_ENTCC |
| 17444_plasmid_0 | ncrY | *Phytobacter ursingii* | Pu-PT2 | 4 | GKPONK_0162 | BAC0266\|ncrY\|tr\|Q06VT0\|Q06VT0_9BACT | 100 | 136 | 0 | 0 | 1 | 136 | 5 | 140 | 1,67E-85 | 282 | 100 | BAC0266\|ncrY\|tr\|Q06VT0\|Q06VT0_9BACT |
| 17444_plasmid_0 | pcoA | *Phytobacter ursingii* | Pu-PT2 | 4 | GKPONK_0038 | BAC0303\|pcoA\|sp\|Q47452\|PCOA_ECOLX | 100 | 605 | 0 | 0 | 1 | 605 | 1 | 605 | 0 | 1255 | 100 | BAC0303\|pcoA\|sp\|Q47452\|PCOA_ECOLX |
| 17444_plasmid_0 | pcoB | *Phytobacter ursingii* | Pu-PT2 | 4 | GKPONK_0037 | BAC0304\|pcoB\|sp\|Q47453\|PCOB_ECOLX | 99.662 | 296 | 1 | 0 | 3 | 298 | 1 | 296 | 0 | 608 | 99 | BAC0304\|pcoB\|sp\|Q47453\|PCOB_ECOLX |
| 17444_plasmid_0 | pcoC | *Phytobacter ursingii* | Pu-PT2 | 4 | GKPONK_0036 | BAC0305\|pcoC\|sp\|Q47454\|PCOC_ECOLX | 100 | 126 | 0 | 0 | 1 | 126 | 1 | 126 | 1,04E-75 | 256 | 100 | BAC0305\|pcoC\|sp\|Q47454\|PCOC_ECOLX |
| 17444_plasmid_0 | pcoD | *Phytobacter ursingii* | Pu-PT2 | 4 | GKPONK_0035 | BAC0306\|pcoD\|sp\|Q47455\|PCOD_ECOLX | 100 | 309 | 0 | 0 | 1 | 309 | 1 | 309 | 0 | 612 | 100 | BAC0306\|pcoD\|sp\|Q47455\|PCOD_ECOLX |
| 17444_plasmid_0 | pcoE | *Phytobacter ursingii* | Pu-PT2 | 4 | GKPONK_0032 | BAC0307\|pcoE\|sp\|Q47459\|PCOE_ECOLX | 90.972 | 144 | 13 | 0 | 1 | 144 | 1 | 144 | 1.94e-83 | 237 | 100 | BAC0307\|pcoE\|sp\|Q47459\|PCOE_ECOLX |
| 17444_plasmid_0 | pcoR | *Phytobacter ursingii* | Pu-PT2 | 4 | GKPONK_0034 | BAC0308\|pcoR\|sp\|Q47456\|PCOR_ECOLX | 100 | 226 | 0 | 0 | 1 | 226 | 1 | 226 | 6,75E-153 | 457 | 100 | BAC0308\|pcoR\|sp\|Q47456\|PCOR_ECOLX |
| 17444_plasmid_0 | pcoS | *Phytobacter ursingii* | Pu-PT2 | 4 | GKPONK_0033 | BAC0309\|pcoS\|sp\|Q47457\|PCOS_ECOLX | 98.712 | 466 | 6 | 0 | 1 | 466 | 1 | 466 | 0 | 945 | 100 | BAC0309\|pcoS\|sp\|Q47457\|PCOS_ECOLX |
| 17444_plasmid_0 | silA | *Phytobacter ursingii* | Pu-PT2 | 4 | GKPONK_0045 | BAC0341\|silA\|sp\|Q9ZHC9\|SILA_SALTM | 99.141 | 1048 | 9 | 0 | 1 | 1048 | 1 | 1048 | 0 | 2103 | 100 | BAC0341\|silA\|sp\|Q9ZHC9\|SILA_SALTM |
| 17444_plasmid_0 | silB | *Phytobacter ursingii* | Pu-PT2 | 4 | GKPONK_0046 | BAC0342\|silB\|sp\|Q9ZHD0\|SILB_SALTM | 96.047 | 430 | 17 | 0 | 1 | 430 | 1 | 430 | 0 | 857 | 100 | BAC0342\|silB\|sp\|Q9ZHD0\|SILB_SALTM |
| 17444_plasmid_0 | silC | *Phytobacter ursingii* | Pu-PT2 | 4 | GKPONK_0048 | BAC0343\|silC\|sp\|Q9ZHD2\|SILC_SALTM | 96.529 | 461 | 16 | 0 | 1 | 461 | 1 | 461 | 0 | 907 | 100 | BAC0343\|silC\|sp\|Q9ZHD2\|SILC_SALTM |
| 17444_plasmid_0 | silE | *Phytobacter ursingii* | Pu-PT2 | 4 | GKPONK_0051 | BAC0344\|silE\|sp\|Q9Z4N3\|SILE_SALTM | 85.315 | 143 | 21 | 0 | 1 | 143 | 1 | 143 | 1,68E-72 | 249 | 100 | BAC0344\|silE\|sp\|Q9Z4N3\|SILE_SALTM |
| 17444_plasmid_0 | silF | *Phytobacter ursingii* | Pu-PT2 | 4 | GKPONK_0047 | tr\|R4WBT7\|R4WBT7_KLEPN | 97.436 | 117 | 3 | 0 | 1 | 117 | 1 | 117 | 1.37e-82 | 232 | 100 | tr\|R4WBT7\|R4WBT7_KLEPN |
| 17444_plasmid_0 | silP | *Phytobacter ursingii* | Pu-PT2 | 4 | GKPONK_0043 | BAC0346\|silP\|sp\|Q9ZHC7\|SILP_SALTM | 97.052 | 814 | 23 | 1 | 1 | 813 | 11 | 824 | 0 | 1610 | 100 | BAC0346\|silP\|sp\|Q9ZHC7\|SILP_SALTM |
| 17444_plasmid_0 | silR | *Phytobacter ursingii* | Pu-PT2 | 4 | GKPONK_0049 | BAC0347\|silR\|sp\|Q9ZHD3\|SILR_SALTM | 92.982 | 228 | 14 | 2 | 1 | 226 | 1 | 228 | 1,07E-136 | 419 | 100 | BAC0347\|silR\|sp\|Q9ZHD3\|SILR_SALTM |
| 17444_plasmid_0 | silS | *Phytobacter ursingii* | Pu-PT2 | 4 | GKPONK_0050 | BAC0348\|silS\|sp\|Q9ZHD4\|SILS_SALTM | 92.915 | 494 | 31 | 3 | 1 | 490 | 1 | 494 | 0 | 923 | 99 | BAC0348\|silS\|sp\|Q9ZHD4\|SILS_SALTM |
| 17444_chromosome | acrA | *Phytobacter ursingii* | Pu-PT2 | | JIJMLP_02390 | BAC0005\|acrA\|sp\|P0AE06\|ACRA_ECOLI | 84.461 | 399 | 60 | 1 | 1 | 399 | 1 | 397 | 0 | 647 | 100 | BAC0005\|acrA\|sp\|P0AE06\|ACRA_ECOLI |
| 17444_chromosome | acrB | *Phytobacter ursingii* | Pu-PT2 | | JIJMLP_02391 | BAC0006\|acrB\|sp\|P31224\|ACRB_ECOLI | 89.514 | 1049 | 110 | 0 | 1 | 1049 | 1 | 1049 | 0 | 1915 | 100 | BAC0006\|acrB\|sp\|P31224\|ACRB_ECOLI |
| 17444_chromosome | acrD | *Phytobacter ursingii* | Pu-PT2 | | JIJMLP_03312 | BAC0563\|acrD\|tr\|Q8ZN77\|Q8ZN77_SALTY | 90.628 | 1035 | 97 | 0 | 1 | 1035 | 1 | 1035 | 0 | 1943 | 99 | BAC0563\|acrD\|tr\|Q8ZN77\|Q8ZN77_SALTY |
| 17444_chromosome | actP/yjcG | *Phytobacter ursingii* | Pu-PT2 | | JIJMLP_05163 | BAC0564\|actP/yjcG\|sp\|P32705\|ACTP_ECOL | 91.075 | 549 | 49 | 0 | 1 | 549 | 1 | 549 | 0 | 1011 | 100 | BAC0564\|actP/yjcG\|sp\|P32705\|ACTP_ECOLI |
| 17444_chromosome | arsA | *Phytobacter ursingii* | Pu-PT2 | | JIJMLP_00003 | BAC0571\|arsA\|sp\|O50593\|ARSA_ACIMA | 93.986 | 582 | 35 | 0 | 1 | 582 | 1 | 582 | 0 | 1121 | 99 | BAC0571\|arsA\|sp\|O50593\|ARSA_ACIMA |
| 17444_chromosome | arsB | *Phytobacter ursingii* | Pu-PT2 | | JIJMLP_00607 | BAC0578\|arsB\|tr\|O50594\|O50594_ACIMU | 97.487 | 199 | 5 | 0 | 1 | 199 | 231 | 429 | 2.54e-135 | 381 | 100 | BAC0578\|arsB\|tr\|O50594\|O50594_ACIMU |
| 17444_chromosome | arsB | *Phytobacter ursingii* | Pu-PT2 | | JIJMLP_04429 | BAC0578\|arsB\|tr\|O50594\|O50594_ACIMU | 87.383 | 428 | 54 | 0 | 1 | 428 | 1 | 428 | 0 | 726 | 99 | BAC0578\|arsB\|tr\|O50594\|O50594_ACIMU |
| 17444_chromosome | arsC | *Phytobacter ursingii* | Pu-PT2 | | JIJMLP_00608 | BAC0584\|arsC\|sp\|O50595\|ARSC_ACIMA | 95.035 | 141 | 7 | 0 | 1 | 141 | 1 | 141 | 5.36e-100 | 278 | 100 | BAC0584\|arsC\|sp\|O50595\|ARSC_ACIMA |
| 17444_chromosome | arsC | *Phytobacter ursingii* | Pu-PT2 | | JIJMLP_04430 | BAC0582\|arsC\|sp\|P08692\|ARSC1_ECOLX | 84.286 | 140 | 22 | 0 | 1 | 140 | 1 | 140 | 4,57E-73 | 251 | 99 | BAC0582\|arsC\|sp\|P08692\|ARSC1_ECOLX |
| 17444_chromosome | arsD | *Phytobacter ursingii* | Pu-PT2 | | JIJMLP_00002 | BAC0587\|arsD\|sp\|P52148\|ARSD2_ECOLX | 91.667 | 120 | 10 | 0 | 1 | 120 | 1 | 120 | 6.37e-83 | 233 | 100 | BAC0587\|arsD\|sp\|P52148\|ARSD2_ECOLX |
| 17444_chromosome | arsR | *Phytobacter ursingii* | Pu-PT2 | | JIJMLP_00001 | BAC0589\|arsR\|sp\|P15905\|ARSR1_ECOLX | 85.345 | 116 | 17 | 0 | 1 | 116 | 2 | 117 | 5,91E-58 | 208 | 100 | BAC0589\|arsR\|sp\|P15905\|ARSR1_ECOLX |

| | | | | | | | | | | | | | | | | | | |
|---|---|---|---|---|---|---|---|---|---|---|---|---|---|---|---|---|---|---|
| 17444_chromosome | baeR | *Phytobacter ursingii* | Pu-PT2 | | JIJMLP_01041 | BAC0039\|baeR\|sp\|P69228\|BAER_ECOLI | 93.333 | 240 | 16 | 0 | 1 | 240 | 1 | 240 | 1,82E-151 | 457 | 100 | BAC0039\|baeR\|sp\|P69228\|BAER_ECOLI |
| 17444_chromosome | bcr | *Phytobacter ursingii* | Pu-PT2 | | JIJMLP_02550 | BAC0041\|bcr\|sp\|P28246\|BCR_ECOLI | 86.364 | 396 | 54 | 0 | 1 | 396 | 1 | 396 | 0 | 663 | 99 | BAC0041\|bcr\|sp\|P28246\|BCR_ECOLI |
| 17444_chromosome | bhsA/ycfR/com | *Phytobacter ursingii* | Pu-PT2 | | JIJMLP_03695 | BAC0049\|bhsA/ycfR/comC\|sp\|P0AB40\|BHSA | 81.176 | 85 | 16 | 0 | 1 | 85 | 1 | 85 | 8.06e-48 | 142 | 100 | BAC0049\|bhsA/ycfR/comC\|sp\|P0AB40\|BHSA_ |
| 17444_chromosome | copA | *Phytobacter ursingii* | Pu-PT2 | | JIJMLP_01490 | BAC0725\|copA\|sp\|Q59385\|COPA_ECOLI | 85.132 | 834 | 123 | 1 | 1 | 833 | 1 | 834 | 0 | 1400 | 100 | BAC0725\|copA\|sp\|Q59385\|COPA_ECOLI |
| 17444_chromosome | corA | *Phytobacter ursingii* | Pu-PT2 | | JIJMLP_00072 | BAC0641\|corA\|sp\|P0A2R8\|CORA_SALTY | 95.253 | 316 | 15 | 0 | 1 | 316 | 1 | 316 | 0 | 616 | 100 | BAC0641\|corA\|sp\|P0A2R8\|CORA_SALTY |
| 17444_chromosome | corC | *Phytobacter ursingii* | Pu-PT2 | | JIJMLP_00490 | BAC0088\|corC\|sp\|P0A2L3\|CORC_SALTY | 93.836 | 292 | 17 | 1 | 1 | 291 | 1 | 292 | 0 | 528 | 100 | BAC0088\|corC\|sp\|P0A2L3\|CORC_SALTY |
| 17444_chromosome | corD | *Phytobacter ursingii* | Pu-PT2 | | JIJMLP_04124 | BAC0644\|corD\|sp\|Q56017\|APAG_SALTY | 85.6 | 125 | 18 | 0 | 1 | 125 | 1 | 125 | 1,25E-61 | 221 | 100 | BAC0644\|corD\|sp\|Q56017\|APAG_SALTY |
| 17444_chromosome | cpxA | *Phytobacter ursingii* | Pu-PT2 | | JIJMLP_01885 | BAC0532\|cpxA\|tr\|C4WZK5\|C4WZK5_KLEPN | 94.311 | 457 | 26 | 0 | 1 | 457 | 1 | 457 | 0 | 819 | 100 | BAC0532\|cpxA\|tr\|C4WZK5\|C4WZK5_KLEPN |
| 17444_chromosome | cpxR | *Phytobacter ursingii* | Pu-PT2 | | JIJMLP_01886 | BAC0533\|cpxR\|tr\|C4WZK6\|C4WZK6_KLEPN | 96.121 | 232 | 9 | 0 | 1 | 232 | 1 | 232 | 4.62e-155 | 425 | 100 | BAC0533\|cpxR\|tr\|C4WZK6\|C4WZK6_KLEPN |
| 17444_chromosome | cueR/ybbI | *Phytobacter ursingii* | Pu-PT2 | | JIJMLP_01489 | BAC0105\|cueR/ybbI\|sp\|P0A9G4\|CUER_ECO | 85.075 | 134 | 20 | 0 | 1 | 134 | 1 | 134 | 9,91E-72 | 244 | 96 | BAC0105\|cueR/ybbI\|sp\|P0A9G4\|CUER_ECOL |
| 17444_chromosome | cutE/lnt | *Phytobacter ursingii* | Pu-PT2 | | JIJMLP_00489 | BAC0115\|cutE/lnt\|sp\|P23930\|LNT_ECOLI | 83.953 | 511 | 82 | 0 | 1 | 511 | 1 | 511 | 0 | 887 | 99 | BAC0115\|cutE/lnt\|sp\|P23930\|LNT_ECOLI |
| 17444_chromosome | dsbA | *Phytobacter ursingii* | Pu-PT2 | | JIJMLP_01815 | BAC0136\|dsbA\|sp\|P0AEG4\|DSBA_ECOLI | 81.25 | 208 | 38 | 1 | 1 | 207 | 1 | 208 | 5.04e-131 | 362 | 100 | BAC0136\|dsbA\|sp\|P0AEG4\|DSBA_ECOLI |
| 17444_chromosome | dsbB | *Phytobacter ursingii* | Pu-PT2 | | JIJMLP_04343 | BAC0137\|dsbB\|sp\|P0A6M2\|DSBB_ECOLI | 81.818 | 176 | 32 | 0 | 1 | 176 | 1 | 176 | 2.84e-111 | 310 | 100 | BAC0137\|dsbB\|sp\|P0A6M2\|DSBB_ECOLI |
| 17444_chromosome | dsbC | *Phytobacter ursingii* | Pu-PT2 | | JIJMLP_03074 | BAC0138\|dsbC\|sp\|P0AEG6\|DSBC_ECOLI | 81.435 | 237 | 43 | 1 | 1 | 237 | 1 | 236 | 4.6e-150 | 413 | 100 | BAC0138\|dsbC\|sp\|P0AEG6\|DSBC_ECOLI |
| 17444_chromosome | emmdR | *Phytobacter ursingii* | Pu-PT2 | | JIJMLP_05251 | BAC0146\|emmdR\|tr\|D5CJ69\|D5CJ69_ENTC | 89.542 | 459 | 48 | 0 | 1 | 459 | 1 | 459 | 0 | 825 | 99 | BAC0146\|emmdR\|tr\|D5CJ69\|D5CJ69_ENTCC |
| 17444_chromosome | emrA | *Phytobacter ursingii* | Pu-PT2 | | JIJMLP_02367 | BAC0147\|emrA\|sp\|P27303\|EMRA_ECOLI | 83.077 | 390 | 66 | 0 | 1 | 390 | 1 | 390 | 0 | 660 | 100 | BAC0147\|emrA\|sp\|P27303\|EMRA_ECOLI |
| 17444_chromosome | emrB | *Phytobacter ursingii* | Pu-PT2 | | JIJMLP_02366 | BAC0148\|emrB\|sp\|P0AEJ0\|EMRB_ECOLI | 93.625 | 502 | 32 | 0 | 1 | 502 | 1 | 502 | 0 | 938 | 98 | BAC0148\|emrB\|sp\|P0AEJ0\|EMRB_ECOLI |
| 17444_chromosome | emrD | *Phytobacter ursingii* | Pu-PT2 | | JIJMLP_04615 | BAC0149\|emrD\|sp\|P31442\|EMRD_ECOLI | 82.741 | 394 | 67 | 1 | 1 | 394 | 1 | 393 | 0 | 570 | 95 | BAC0149\|emrD\|sp\|P31442\|EMRD_ECOLI |
| 17444_chromosome | emrR | *Phytobacter ursingii* | Pu-PT2 | | JIJMLP_02368 | BAC0559\|emrR\|sp\|P0ACR9\|MPRA_ECOLI | 90.857 | 175 | 16 | 0 | 1 | 175 | 1 | 175 | 4.55e-121 | 334 | 99 | BAC0559\|emrR\|sp\|P0ACR9\|MPRA_ECOLI |
| 17444_chromosome | fabI | *Phytobacter ursingii* | Pu-PT2 | | JIJMLP_00933 | BAC0156\|fabI\|sp\|P0AEK4\|FABI_ECOLI | 93.893 | 262 | 16 | 0 | 1 | 262 | 1 | 262 | 0 | 510 | 100 | BAC0156\|fabI\|sp\|P0AEK4\|FABI_ECOLI |
| 17444_chromosome | fieF/yiip | *Phytobacter ursingii* | Pu-PT2 | | JIJMLP_01888 | BAC0167\|fieF/yiip\|sp\|P69380\|FIEF_ECOLI | 87.671 | 292 | 36 | 0 | 1 | 292 | 1 | 292 | 0 | 516 | 99 | BAC0167\|fieF/yiip\|sp\|P69380\|FIEF_ECOLI |
| 17444_chromosome | glpF | *Phytobacter ursingii* | Pu-PT2 | | JIJMLP_01901 | BAC0181\|glpF\|sp\|P0AER0\|GLPF_ECOLI | 89.362 | 282 | 29 | 1 | 1 | 282 | 1 | 281 | 0 | 515 | 100 | BAC0181\|glpF\|sp\|P0AER0\|GLPF_ECOLI |
| 17444_chromosome | glpF | *Phytobacter ursingii* | Pu-PT2 | | JIJMLP_02996 | BAC0181\|glpF\|sp\|P0AER0\|GLPF_ECOLI | 92.308 | 78 | 6 | 0 | 1 | 78 | 1 | 78 | 2.81e-47 | 147 | 94 | BAC0181\|glpF\|sp\|P0AER0\|GLPF_ECOLI |
| 17444_chromosome | ibpA | *Phytobacter ursingii* | Pu-PT2 | | JIJMLP_04603 | BAC0194\|ibpA\|sp\|P0C054\|IBPA_ECOLI | 94.161 | 137 | 8 | 0 | 1 | 137 | 1 | 137 | 1.9e-95 | 266 | 100 | BAC0194\|ibpA\|sp\|P0C054\|IBPA_ECOLI |
| 17444_chromosome | ibpB | *Phytobacter ursingii* | Pu-PT2 | | JIJMLP_04604 | BAC0195\|ibpB\|sp\|P0C058\|IBPB_ECOLI | 80.986 | 142 | 27 | 0 | 1 | 142 | 1 | 142 | 5,01E-70 | 243 | 100 | BAC0195\|ibpB\|sp\|P0C058\|IBPB_ECOLI |
| 17444_chromosome | iclR | *Phytobacter ursingii* | Pu-PT2 | | JIJMLP_02096 | BAC0196\|iclR\|sp\|P16528\|ICLR_ECOLI | 87.591 | 274 | 34 | 0 | 1 | 274 | 1 | 274 | 0 | 496 | 99 | BAC0196\|iclR\|sp\|P16528\|ICLR_ECOLI |
| 17444_chromosome | kexD | *Phytobacter ursingii* | Pu-PT2 | | JIJMLP_05087 | BAC0492\|kexD\|tr\|A6TA71\|A6TA71_KLEP7 | 86.307 | 1037 | 142 | 0 | 1 | 1037 | 1 | 1037 | 0 | 1838 | 99 | BAC0492\|kexD\|tr\|A6TA71\|A6TA71_KLEP7 |
| 17444_chromosome | kpnE | *Phytobacter ursingii* | Pu-PT2 | | JIJMLP_00812 | BAC0476\|kpnE\|tr\|C4X7Z3\|C4X7Z3_KLEPN | 81.667 | 120 | 22 | 0 | 1 | 120 | 1 | 120 | 7.34e-65 | 188 | 100 | BAC0476\|kpnE\|tr\|C4X7Z3\|C4X7Z3_KLEPN |
| 17444_chromosome | kpnF | *Phytobacter ursingii* | Pu-PT2 | | JIJMLP_00813 | BAC0477\|kpnF\|tr\|C4X7Z4\|C4X7Z4_KLEPN | 82.569 | 109 | 19 | 0 | 1 | 109 | 1 | 109 | 1.02e-61 | 179 | 100 | BAC0477\|kpnF\|tr\|C4X7Z4\|C4X7Z4_KLEPN |
| 17444_chromosome | kpnO | *Phytobacter ursingii* | Pu-PT2 | | JIJMLP_02567 | BAC0529\|kpnO\|tr\|C4XBC3\|C4XBC3_KLEPN | 81.333 | 375 | 58 | 3 | 1 | 373 | 1 | 365 | 0 | 603 | 100 | BAC0529\|kpnO\|tr\|C4XBC3\|C4XBC3_KLEPN |
| 17444_chromosome | marA | *Phytobacter ursingii* | Pu-PT2 | | JIJMLP_00384 | BAC0560\|marA\|sp\|P0ACH5\|MARA_ECOLI | 92.126 | 127 | 10 | 0 | 1 | 127 | 1 | 127 | 2,63E-71 | 245 | 100 | BAC0560\|marA\|sp\|P0ACH5\|MARA_ECOLI |
| 17444_chromosome | marR | *Phytobacter ursingii* | Pu-PT2 | | JIJMLP_00385 | BAC0561\|marR\|sp\|P27245\|MARR_ECOLI | 87.5 | 144 | 18 | 0 | 11 | 154 | 1 | 144 | 5,68E-79 | 266 | 94 | BAC0561\|marR\|sp\|P27245\|MARR_ECOLI |
| 17444_chromosome | mdfA/cmr | *Phytobacter ursingii* | Pu-PT2 | | JIJMLP_01230 | BAC0208\|mdfA/cmr\|sp\|P0AEY8\|MDFA_ECO | 86.308 | 409 | 56 | 0 | 1 | 409 | 1 | 409 | 0 | 713 | 99 | BAC0208\|mdfA/cmr\|sp\|P0AEY8\|MDFA_ECOL |
| 17444_chromosome | mdtB/yegN | *Phytobacter ursingii* | Pu-PT2 | | JIJMLP_01037 | BAC0211\|mdtB/yegN\|sp\|P76398\|MDTB_ECO | 89.808 | 1040 | 106 | 0 | 1 | 1040 | 1 | 1040 | 0 | 1830 | 100 | BAC0211\|mdtB/yegN\|sp\|P76398\|MDTB_ECOL |
| 17444_chromosome | mdtC/yegO | *Phytobacter ursingii* | Pu-PT2 | | JIJMLP_01038 | BAC0212\|mdtC/yegO\|sp\|P76399\|MDTC_ECO | 90.049 | 1025 | 102 | 0 | 1 | 1025 | 1 | 1025 | 0 | 1827 | 100 | BAC0212\|mdtC/yegO\|sp\|P76399\|MDTC_ECO |
| 17444_chromosome | mdtG/yceE | *Phytobacter ursingii* | Pu-PT2 | | JIJMLP_03633 | BAC0215\|mdtG/yceE\|sp\|P25744\|MDTG_ECO | 84.328 | 402 | 60 | 1 | 2 | 403 | 5 | 403 | 0 | 660 | 98 | BAC0215\|mdtG/yceE\|sp\|P25744\|MDTG_ECO |
| 17444_chromosome | mdtK/ydhE | *Phytobacter ursingii* | Pu-PT2 | | JIJMLP_03857 | BAC0218\|mdtK/ydhE\|sp\|P37340\|MDTK_ECO | 88.84 | 457 | 51 | 0 | 1 | 457 | 1 | 457 | 0 | 811 | 100 | BAC0218\|mdtK/ydhE\|sp\|P37340\|MDTK_ECOL |
| 17444_chromosome | mgtA | *Phytobacter ursingii* | Pu-PT2 | | JIJMLP_05003 | BAC0087\|mgtA\|sp\|P0ABB8\|ATMA_ECOLI | 85.794 | 901 | 125 | 1 | 1 | 901 | 1 | 898 | 0 | 1608 | 100 | BAC0087\|mgtA\|sp\|P0ABB8\|ATMA_ECOLI |
| 17444_chromosome | mntH/yfeP | *Phytobacter ursingii* | Pu-PT2 | | JIJMLP_00284 | BAC0251\|mntH/yfeP\|sp\|P0A769\|MNTH_ECO | 89.563 | 412 | 43 | 0 | 1 | 412 | 1 | 412 | 0 | 728 | 100 | BAC0251\|mntH/yfeP\|sp\|P0A769\|MNTH_ECOL |
| 17444_chromosome | mntP/yebN | *Phytobacter ursingii* | Pu-PT2 | | JIJMLP_04317 | BAC0252\|mntP/yebN\|sp\|P76264\|MNTP_ECO | 84.409 | 186 | 29 | 0 | 1 | 186 | 1 | 186 | 7,45E-101 | 322 | 99 | BAC0252\|mntP/yebN\|sp\|P76264\|MNTP_ECO |
| 17444_chromosome | mntR | *Phytobacter ursingii* | Pu-PT2 | | JIJMLP_00462 | BAC0253\|mntR\|sp\|P0A9F1\|MNTR_ECOLI | 88.235 | 153 | 17 | 1 | 1 | 152 | 1 | 153 | 2.04e-93 | 263 | 97 | BAC0253\|mntR\|sp\|P0A9F1\|MNTR_ECOLI |
| 17444_chromosome | modA | *Phytobacter ursingii* | Pu-PT2 | | JIJMLP_02958 | BAC0609\|modA\|sp\|P37329\|MODA_ECOLI | 83.922 | 255 | 41 | 0 | 1 | 255 | 1 | 255 | 1,01E-144 | 441 | 99 | BAC0609\|modA\|sp\|P37329\|MODA_ECOLI |
| 17444_chromosome | modB | *Phytobacter ursingii* | Pu-PT2 | | JIJMLP_02959 | BAC0610\|modB\|sp\|P0AF01\|MODB_ECOLI | 92.14 | 229 | 18 | 0 | 1 | 229 | 1 | 229 | 2.25e-140 | 387 | 100 | BAC0610\|modB\|sp\|P0AF01\|MODB_ECOLI |
| 17444_chromosome | modC | *Phytobacter ursingii* | Pu-PT2 | | JIJMLP_02960 | BAC0611\|modC\|sp\|P09833\|MODC_ECOLI | 86.08 | 352 | 49 | 0 | 1 | 352 | 1 | 352 | 0 | 587 | 100 | BAC0611\|modC\|sp\|P09833\|MODC_ECOLI |
| 17444_chromosome | nfsA | *Phytobacter ursingii* | Pu-PT2 | | JIJMLP_01215 | BAC0540\|nfsA\|sp\|P17117\|NFSA_ECOLI | 82.083 | 240 | 43 | 0 | 1 | 240 | 1 | 240 | 1,59E-129 | 402 | 100 | BAC0540\|nfsA\|sp\|P17117\|NFSA_ECOLI |
| 17444_chromosome | nikA | *Phytobacter ursingii* | Pu-PT2 | | JIJMLP_04675 | BAC0270\|nikA\|sp\|P33590\|NIKA_ECOLI | 81.071 | 523 | 99 | 0 | 1 | 523 | 2 | 524 | 0 | 898 | 100 | BAC0270\|nikA\|sp\|P33590\|NIKA_ECOLI |
| 17444_chromosome | nikB | *Phytobacter ursingii* | Pu-PT2 | | JIJMLP_04676 | BAC0271\|nikB\|sp\|P33591\|NIKB_ECOLI | 83.706 | 313 | 51 | 0 | 1 | 313 | 1 | 313 | 0 | 546 | 99 | BAC0271\|nikB\|sp\|P33591\|NIKB_ECOLI |
| 17444_chromosome | nikC | *Phytobacter ursingii* | Pu-PT2 | | JIJMLP_04677 | BAC0272\|nikC\|sp\|P0AFA9\|NIKC_ECOLI | 85.199 | 277 | 41 | 0 | 1 | 277 | 1 | 277 | 9.89e-164 | 451 | 100 | BAC0272\|nikC\|sp\|P0AFA9\|NIKC_ECOLI |
| 17444_chromosome | nikR | *Phytobacter ursingii* | Pu-PT2 | | JIJMLP_04680 | BAC0275\|nikR\|sp\|P0A6Z6\|NIKR_ECOLI | 84.848 | 132 | 20 | 0 | 1 | 132 | 1 | 132 | 3.37e-71 | 206 | 89 | BAC0275\|nikR\|sp\|P0A6Z6\|NIKR_ECOLI |
| 17444_chromosome | oqxA | *Phytobacter ursingii* | Pu-PT2 | | JIJMLP_00637 | BAC0294\|oqxA\|tr\|Q69HW3\|Q69HW3_ECOL | 90.793 | 391 | 36 | 0 | 1 | 391 | 1 | 391 | 0 | 690 | 100 | BAC0294\|oqxA\|tr\|Q69HW3\|Q69HW3_ECOLX |
| 17444_chromosome | oqxB | *Phytobacter ursingii* | Pu-PT2 | | JIJMLP_00636 | BAC0295\|oqxB\|tr\|Q69HW2\|Q69HW2_ECOL | 97.143 | 1050 | 30 | 0 | 1 | 1050 | 1 | 1050 | 0 | 2064 | 100 | BAC0295\|oqxB\|tr\|Q69HW2\|Q69HW2_ECOLX |
| 17444_chromosome | ostA/lptD | *Phytobacter ursingii* | Pu-PT2 | | JIJMLP_04128 | BAC0296\|ostA/lptD\|sp\|P31554\|LPTD_ECOLI | 82.015 | 784 | 137 | 3 | 9 | 788 | 1 | 784 | 0 | 1364 | 99 | BAC0296\|ostA/lptD\|sp\|P31554\|LPTD_ECOLI |
| 17444_chromosome | oxyRkp | *Phytobacter ursingii* | Pu-PT2 | | JIJMLP_01941 | BAC0536\|oxyRkp\|tr\|C4WZN6\|C4WZN6_KLE | 97.705 | 305 | 7 | 0 | 1 | 305 | 1 | 305 | 0 | 611 | 100 | BAC0536\|oxyRkp\|tr\|C4WZN6\|C4WZN6_KLEP |
| 17444_chromosome | phoB | *Phytobacter ursingii* | Pu-PT2 | | JIJMLP_03711 | BAC0530\|phoB\|tr\|C4X6T6\|C4X6T6_KLEPN | 90.991 | 222 | 20 | 0 | 1 | 222 | 15 | 236 | 3,26E-136 | 417 | 99 | BAC0530\|phoB\|tr\|C4X6T6\|C4X6T6_KLEPN |
| 17444_chromosome | phoR | *Phytobacter ursingii* | Pu-PT2 | | JIJMLP_03710 | BAC0531\|phoR\|tr\|C4X6T5\|C4X6T5_KLEPN | 80.913 | 482 | 91 | 1 | 1 | 481 | 1 | 482 | 0 | 830 | 99 | BAC0531\|phoR\|tr\|C4X6T5\|C4X6T5_KLEPN |
| 17444_chromosome | pitA | *Phytobacter ursingii* | Pu-PT2 | | JIJMLP_00449 | BAC0312\|pitA\|sp\|P0AFJ7\|PITA_ECOLI | 85.972 | 499 | 69 | 1 | 1 | 498 | 1 | 499 | 0 | 848 | 100 | BAC0312\|pitA\|sp\|P0AFJ7\|PITA_ECOLI |
| 17444_chromosome | pstA | *Phytobacter ursingii* | Pu-PT2 | | JIJMLP_04573 | BAC0315\|pstA\|sp\|P07654\|PSTA_ECOLI | 90.847 | 295 | 27 | 0 | 1 | 295 | 1 | 295 | 0 | 538 | 100 | BAC0315\|pstA\|sp\|P07654\|PSTA_ECOLI |
| 17444_chromosome | pstB | *Phytobacter ursingii* | Pu-PT2 | | JIJMLP_04574 | BAC0316\|pstB\|sp\|P0AAH0\|PSTB_ECOLI | 97.276 | 257 | 7 | 0 | 1 | 257 | 1 | 257 | 0 | 526 | 100 | BAC0316\|pstB\|sp\|P0AAH0\|PSTB_ECOLI |
| 17444_chromosome | pstC | *Phytobacter ursingii* | Pu-PT2 | | JIJMLP_04572 | BAC0317\|pstC\|sp\|P0AGH8\|PSTC_ECOLI | 94.671 | 319 | 17 | 0 | 1 | 319 | 1 | 319 | 0 | 593 | 100 | BAC0317\|pstC\|sp\|P0AGH8\|PSTC_ECOLI |
| 17444_chromosome | pstS | *Phytobacter ursingii* | Pu-PT2 | | JIJMLP_04571 | BAC0318\|pstS\|sp\|P0AG82\|PSTS_ECOLI | 87.861 | 346 | 42 | 0 | 1 | 346 | 1 | 346 | 0 | 602 | 100 | BAC0318\|pstS\|sp\|P0AG82\|PSTS_ECOLI |
| 17444_chromosome | rcnR/yohL | *Phytobacter ursingii* | Pu-PT2 | | JIJMLP_03219 | BAC0332\|rcnR/yohL\|sp\|P64530\|RCNR_ECO | 87.778 | 90 | 11 | 0 | 1 | 90 | 1 | 90 | 2,35E-39 | 161 | 100 | BAC0332\|rcnR/yohL\|sp\|P64530\|RCNR_ECOL |
| 17444_chromosome | robA | *Phytobacter ursingii* | Pu-PT2 | | JIJMLP_04065 | BAC0334\|robA\|sp\|P0ACI0\|ROB_ECOLI | 82.007 | 289 | 52 | 0 | 1 | 289 | 1 | 289 | 0 | 498 | 100 | BAC0334\|robA\|sp\|P0ACI0\|ROB_ECOLI |
| 17444_chromosome | rpoS | *Phytobacter ursingii* | Pu-PT2 | | JIJMLP_02890 | BAC0335\|rpoS\|sp\|P35540\|RPOS_SHIFL | 98.788 | 330 | 4 | 0 | 1 | 330 | 1 | 330 | 0 | 652 | 100 | BAC0335\|rpoS\|sp\|P35540\|RPOS_SHIFL |
| 17444_chromosome | smdA | *Phytobacter ursingii* | Pu-PT2 | | JIJMLP_02425 | BAC0353\|smdA\|tr\|A7VN01\|A7VN01_SERMA | 81.431 | 587 | 109 | 0 | 1 | 587 | 1 | 587 | 0 | 954 | 100 | BAC0353\|smdA\|tr\|A7VN01\|A7VN01_SERMA |
| 17444_chromosome | sodA | *Phytobacter ursingii* | Pu-PT2 | | JIJMLP_01881 | BAC0368\|sodA\|sp\|P00448\|SODM_ECOLI | 96.602 | 206 | 7 | 0 | 1 | 206 | 1 | 206 | 5,55E-137 | 415 | 100 | BAC0368\|sodA\|sp\|P00448\|SODM_ECOLI |
| 17444_chromosome | sodB | *Phytobacter ursingii* | Pu-PT2 | | JIJMLP_03867 | BAC0707\|sodB\|sp\|P0AGD3\|SODF_ECOLI | 90.674 | 193 | 18 | 0 | 1 | 193 | 1 | 193 | 4.61e-133 | 366 | 100 | BAC0707\|sodB\|sp\|P0AGD3\|SODF_ECOLI |
| 17444_chromosome | soxR | *Phytobacter ursingii* | Pu-PT2 | | JIJMLP_05154 | BAC0370\|soxR\|sp\|P0ACS2\|SOXR_ECOLI | 90.132 | 152 | 15 | 0 | 1 | 152 | 1 | 152 | 3.24e-102 | 285 | 100 | BAC0370\|soxR\|sp\|P0ACS2\|SOXR_ECOLI |
| 17444_chromosome | soxS | *Phytobacter ursingii* | Pu-PT2 | | JIJMLP_05153 | BAC0371\|soxS\|sp\|P0A9E2\|SOXS_ECOLI | 90.476 | 105 | 10 | 0 | 1 | 105 | 1 | 105 | 4.9e-69 | 197 | 98 | BAC0371\|soxS\|sp\|P0A9E2\|SOXS_ECOLI |
| 17444_chromosome | sugE | *Phytobacter ursingii* | Pu-PT2 | | JIJMLP_03553 | BAC0378\|sugE\|sp\|P69937\|SUGE_ECOLI | 86.538 | 104 | 14 | 0 | 1 | 104 | 1 | 104 | 1.65e-58 | 171 | 99 | BAC0378\|sugE\|sp\|P69937\|SUGE_ECOLI |
| 17444_chromosome | tolC | *Phytobacter ursingii* | Pu-PT2 | | JIJMLP_03501 | BAC0393\|tolC\|sp\|P02930\|TOLC_ECOLI | 86.777 | 484 | 60 | 2 | 1 | 480 | 1 | 484 | 0 | 823 | 99 | BAC0393\|tolC\|sp\|P02930\|TOLC_ECOLI |
| 17444_chromosome | ychH | *Phytobacter ursingii* | Pu-PT2 | | JIJMLP_04689 | BAC0434\|ychH\|sp\|P0AB49\|YCHH_ECOLI | 86.957 | 92 | 11 | 1 | 1 | 91 | 1 | 92 | 1,89E-30 | 139 | 100 | BAC0434\|ychH\|sp\|P0AB49\|YCHH_ECOLI |
| 17444_chromosome | yieF | *Phytobacter ursingii* | Pu-PT2 | | JIJMLP_04580 | BAC0541\|yieF\|sp\|P0AGE6\|YIEF_ECOLI | 83.422 | 187 | 31 | 0 | 1 | 187 | 1 | 187 | 8,88E-103 | 327 | 99 | BAC0541\|yieF\|sp\|P0AGE6\|YIEF_ECOLI |
| 17444_chromosome | zntR/yhdM | *Phytobacter ursingii* | Pu-PT2 | | JIJMLP_00176 | BAC0462\|zntR/yhdM\|sp\|P0ACS5\|ZNTR_ECO | 86.429 | 140 | 19 | 0 | 1 | 140 | 1 | 140 | 8.27e-91 | 255 | 99 | BAC0462\|zntR/yhdM\|sp\|P0ACS5\|ZNTR_ECO |
| 17444_chromosome | znuB/yebI | *Phytobacter ursingii* | Pu-PT2 | | JIJMLP_04275 | BAC0464\|znuB/yebI\|sp\|P39832\|ZNUB_ECOL | 92.337 | 261 | 20 | 0 | 1 | 261 | 1 | 261 | 7,69E-158 | 475 | 100 | BAC0464\|znuB/yebI\|sp\|P39832\|ZNUB_ECOLI |
| 17444_chromosome | znuC/yebM | *Phytobacter ursingii* | Pu-PT2 | | JIJMLP_04276 | BAC0465\|znuC/yebM\|sp\|P0A9X1\|ZNUC_EC | 88 | 250 | 30 | 0 | 1 | 250 | 1 | 250 | 6,78E-149 | 449 | 99 | BAC0465\|znuC/yebM\|sp\|P0A9X1\|ZNUC_ECO |
| 17444_chromosome | zraR/hydH | *Phytobacter ursingii* | Pu-PT2 | | JIJMLP_00137 | BAC0467\|zraR/hydH\|sp\|P14375\|ZRAR_ECO | 81.982 | 444 | 76 | 2 | 1 | 443 | 1 | 441 | 0 | 733 | 100 | BAC0467\|zraR/hydH\|sp\|P14375\|ZRAR_ECOL |
| 17444_chromosome | zupT/ygiE | *Phytobacter ursingii* | Pu-PT2 | | JIJMLP_03497 | BAC0469\|zupT/ygiE\|sp\|P0A8H3\|ZUPT_ECO | 88.803 | 259 | 27 | 1 | 1 | 259 | 1 | 257 | 9,10E-142 | 431 | 100 | BAC0469\|zupT/ygiE\|sp\|P0A8H3\|ZUPT_ECOL |
| 17444_chromosome | zur/yjbK | *Phytobacter ursingii* | Pu-PT2 | | JIJMLP_05136 | BAC0470\|zur/yjbK\|sp\|P0AC51\|ZUR_ECOLI | 88.304 | 171 | 20 | 0 | 1 | 171 | 1 | 171 | 1.9e-114 | 317 | 100 | BAC0470\|zur/yjbK\|sp\|P0AC51\|ZUR_ECOLI |
| 17458_plasmid_0 | merA | *Phytobacter diazotrophicus* | Pd-PT1 | 1 | KCCPMA_0113 | sp\|P94702\|MERA_ENTAG | 99.465 | 561 | 3 | 0 | 1 | 561 | 1 | 561 | 0 | 1131 | 100 | sp\|P94702\|MERA_ENTAG |
| 17458_plasmid_0 | merC | *Phytobacter diazotrophicus* | Pd-PT1 | 1 | KCCPMA_0112 | BAC0664\|merC\|tr\|O66048\|O66048_PSEST | 80.142 | 141 | 28 | 0 | 1 | 141 | 1 | 141 | 2,01E-63 | 226 | 100 | BAC0664\|merC\|tr\|O66048\|O66048_PSEST |
| 17458_plasmid_0 | merD | *Phytobacter diazotrophicus* | Pd-PT1 | 1 | KCCPMA_0114 | sp\|P0A2Q7\|MERD_ENTAG | 100 | 121 | 0 | 0 | 1 | 121 | 1 | 121 | 1.72e-83 | 235 | 100 | sp\|P0A2Q7\|MERD_ENTAG |
| 17458_plasmid_0 | merE | *Phytobacter diazotrophicus* | Pd-PT1 | 1 | KCCPMA_0115 | BAC0672\|merE\|tr\|Q79BE4\|Q79BE4_PSEST | 96.154 | 78 | 3 | 0 | 1 | 78 | 1 | 78 | 2,00E-51 | 150 | 100 | BAC0672\|merE\|tr\|Q79BE4\|Q79BE4_PSEST |
| 17458_plasmid_0 | merP | *Phytobacter diazotrophicus* | Pd-PT1 | 1 | KCCPMA_0111 | sp\|P0A218\|MERP_ENTCL | 100 | 91 | 0 | 0 | 1 | 91 | 1 | 91 | 9,90E-49 | 182 | 100 | sp\|P0A218\|MERP_ENTCL |
| 17458_plasmid_0 | merR | *Phytobacter diazotrophicus* | Pd-PT1 | 1 | KCCPMA_0109 | BAC0689\|merR\|tr\|Q934S8\|Q934S8_THIFE | 88.742 | 151 | 17 | 0 | 1 | 151 | 1 | 151 | 1.76e-98 | 275 | 100 | BAC0689\|merR\|tr\|Q934S8\|Q934S8_THIFE |
| 17458_plasmid_0 | merT | *Phytobacter diazotrophicus* | Pd-PT1 | 1 | KCCPMA_0110 | sp\|P94700\|MERT_ENTAG | 100 | 120 | 0 | 0 | 2 | 121 | 7 | 126 | 2.75e-84 | 237 | 99 | sp\|P94700\|MERT_ENTAG |
| 17458_chromosome | acrA | *Phytobacter diazotrophicus* | Pd-PT1 | | IAIEKF_04295 | BAC0005\|acrA\|sp\|P0AE06\|ACRA_ECOLI | 84.171 | 398 | 62 | 1 | 1 | 398 | 1 | 397 | 0 | 642 | 100 | BAC0005\|acrA\|sp\|P0AE06\|ACRA_ECOLI |
| 17458_chromosome | acrB | *Phytobacter diazotrophicus* | Pd-PT1 | | IAIEKF_04294 | BAC0006\|acrB\|sp\|P31224\|ACRB_ECOLI | 89.228 | 1049 | 113 | 0 | 1 | 1049 | 1 | 1049 | 0 | 1907 | 100 | BAC0006\|acrB\|sp\|P31224\|ACRB_ECOLI |
| 17458_chromosome | acrD | *Phytobacter diazotrophicus* | Pd-PT1 | | IAIEKF_03934 | BAC0563\|acrD\|tr\|Q8ZN77\|Q8ZN77_SALTY | 90.725 | 1035 | 96 | 0 | 1 | 1035 | 1 | 1035 | 0 | 1945 | 99 | BAC0563\|acrD\|tr\|Q8ZN77\|Q8ZN77_SALTY |
| 17458_chromosome | actP/yjcG | *Phytobacter diazotrophicus* | Pd-PT1 | | IAIEKF_02860 | BAC0564\|actP/yjcG\|sp\|P32705\|ACTP_ECOL | 90.71 | 549 | 51 | 0 | 1 | 549 | 1 | 549 | 0 | 1009 | 100 | BAC0564\|actP/yjcG\|sp\|P32705\|ACTP_ECOLI |
| 17458_chromosome | arsB | *Phytobacter diazotrophicus* | Pd-PT1 | | IAIEKF_04425 | BAC0577\|arsB\|sp\|P74985\|ARSB_YEREN | 90.443 | 429 | 41 | 0 | 1 | 429 | 1 | 429 | 0 | 769 | 100 | BAC0577\|arsB\|sp\|P74985\|ARSB_YEREN |
| 17458_chromosome | arsC | *Phytobacter diazotrophicus* | Pd-PT1 | | IAIEKF_00668 | BAC0584\|arsC\|sp\|O50595\|ARSC_ACIMA | 92.199 | 141 | 11 | 0 | 1 | 141 | 1 | 141 | 3,26E-80 | 269 | 100 | BAC0584\|arsC\|sp\|O50595\|ARSC_ACIMA |

| | | | | | | | | | | | | | | | | | |
|---|---|---|---|---|---|---|---|---|---|---|---|---|---|---|---|---|---|
| 17458_chromosome | arsC | *Phytobacter diazotrophicus* | Pd-PT1 | IAIEKF_04426 | BAC0584\|arsC\|sp\|O50595\|ARSC_ACIMA | 83.688 | 141 | 23 | 0 | 1 | 141 | 1 | 141 | 3,01E-75 | 256 | 100 | BAC0584\|arsC\|sp\|O50595\|ARSC_ACIMA |
| 17458_chromosome | arsH | *Phytobacter diazotrophicus* | Pd-PT1 | IAIEKF_04423 | BAC0034\|arsH\|tr\|E8PS81\|E8PS81_YERPE | 92.241 | 232 | 18 | 0 | 1 | 232 | 1 | 232 | 7,10E-150 | 450 | 100 | BAC0034\|arsH\|tr\|E8PS81\|E8PS81_YERPE |
| 17458_chromosome | arsR | *Phytobacter diazotrophicus* | Pd-PT1 | IAIEKF_04424 | BAC0588\|arsR\|tr\|P74986\|P74986_YEREN | 82.178 | 101 | 17 | 1 | 1 | 100 | 1 | 101 | 9.43e-59 | 172 | 94 | BAC0588\|arsR\|tr\|P74986\|P74986_YEREN |
| 17458_chromosome | baeR | *Phytobacter diazotrophicus* | Pd-PT1 | IAIEKF_01812 | BAC0039\|baeR\|sp\|P69228\|BAER_ECOLI | 93.75 | 240 | 15 | 0 | 1 | 240 | 1 | 240 | 7,63E-154 | 461 | 100 | BAC0039\|baeR\|sp\|P69228\|BAER_ECOLI |
| 17458_chromosome | bcr | *Phytobacter diazotrophicus* | Pd-PT1 | IAIEKF_03169 | BAC0041\|bcr\|sp\|P28246\|BCR_ECOLI | 85.859 | 396 | 56 | 0 | 1 | 396 | 1 | 396 | 0 | 662 | 99 | BAC0041\|bcr\|sp\|P28246\|BCR_ECOLI |
| 17458_chromosome | bhsA/ycfR/com | *Phytobacter diazotrophicus* | Pd-PT1 | IAIEKF_00444 | BAC0049\|bhsA/ycfR/comC\|sp\|P0AB40\|BHSA | 81.176 | 85 | 16 | 0 | 1 | 85 | 1 | 85 | 2,21E-31 | 141 | 100 | BAC0049\|bhsA/ycfR/comC\|sp\|P0AB40\|BHSA_ |
| 17458_chromosome | copA | *Phytobacter diazotrophicus* | Pd-PT1 | IAIEKF_02631 | BAC0725\|copA\|sp\|Q59385\|COPA_ECOLI | 85.252 | 834 | 122 | 1 | 1 | 833 | 1 | 834 | 0 | 1394 | 100 | BAC0725\|copA\|sp\|Q59385\|COPA_ECOLI |
| 17458_chromosome | corA | *Phytobacter diazotrophicus* | Pd-PT1 | IAIEKF_00816 | BAC0641\|corA\|sp\|P0A2R8\|CORA_SALTY | 95.253 | 316 | 15 | 0 | 1 | 316 | 1 | 316 | 0 | 616 | 100 | BAC0641\|corA\|sp\|P0A2R8\|CORA_SALTY |
| 17458_chromosome | corC | *Phytobacter diazotrophicus* | Pd-PT1 | IAIEKF_01482 | BAC0088\|corC\|sp\|P0A2L3\|CORC_SALTY | 93.836 | 292 | 17 | 1 | 1 | 291 | 1 | 292 | 0 | 529 | 100 | BAC0088\|corC\|sp\|P0A2L3\|CORC_SALTY |
| 17458_chromosome | corD | *Phytobacter diazotrophicus* | Pd-PT1 | IAIEKF_05425 | BAC0644\|corD\|sp\|Q56017\|APAG_SALTY | 84.8 | 125 | 19 | 0 | 1 | 125 | 1 | 125 | 2.34e-77 | 220 | 100 | BAC0644\|corD\|sp\|Q56017\|APAG_SALTY |
| 17458_chromosome | cpxA | *Phytobacter diazotrophicus* | Pd-PT1 | IAIEKF_03578 | BAC0532\|cpxA\|tr\|C4WZK5\|C4WZK5_KLEPN | 94.53 | 457 | 25 | 0 | 1 | 457 | 1 | 457 | 0 | 822 | 100 | BAC0532\|cpxA\|tr\|C4WZK5\|C4WZK5_KLEPN |
| 17458_chromosome | cpxR | *Phytobacter diazotrophicus* | Pd-PT1 | IAIEKF_03577 | BAC0533\|cpxR\|tr\|C4WZK6\|C4WZK6_KLEPN | 96.121 | 232 | 9 | 0 | 1 | 232 | 1 | 232 | 4.62e-155 | 425 | 100 | BAC0533\|cpxR\|tr\|C4WZK6\|C4WZK6_KLEPN |
| 17458_chromosome | cueR/ybbI | *Phytobacter diazotrophicus* | Pd-PT1 | IAIEKF_02589 | BAC0105\|cueR/ybbI\|sp\|P0A9G4\|CUER_ECO | 84.328 | 134 | 21 | 0 | 1 | 134 | 1 | 134 | 2.71e-86 | 243 | 97 | BAC0105\|cueR/ybbI\|sp\|P0A9G4\|CUER_ECOI |
| 17458_chromosome | cutA | *Phytobacter diazotrophicus* | Pd-PT1 | IAIEKF_00602 | BAC0113\|cutA\|sp\|P69488\|CUTA_ECOLI | 80.392 | 102 | 20 | 0 | 6 | 107 | 11 | 112 | 8.94e-61 | 177 | 95 | BAC0113\|cutA\|sp\|P69488\|CUTA_ECOLI |
| 17458_chromosome | cutE/lnt | *Phytobacter diazotrophicus* | Pd-PT1 | IAIEKF_01483 | BAC0115\|cutE/lnt\|sp\|P23930\|LNT_ECOLI | 83.398 | 512 | 85 | 0 | 1 | 512 | 1 | 512 | 0 | 882 | 100 | BAC0115\|cutE/lnt\|sp\|P23930\|LNT_ECOLI |
| 17458_chromosome | dsbA | *Phytobacter diazotrophicus* | Pd-PT1 | IAIEKF_03638 | BAC0136\|dsbA\|sp\|P0AEG4\|DSBA_ECOLI | 80.769 | 208 | 39 | 1 | 1 | 207 | 1 | 208 | 3,51E-114 | 360 | 100 | BAC0136\|dsbA\|sp\|P0AEG4\|DSBA_ECOLI |
| 17458_chromosome | dsbB | *Phytobacter diazotrophicus* | Pd-PT1 | IAIEKF_02495 | BAC0137\|dsbB\|sp\|P0A6M2\|DSBB_ECOLI | 82.955 | 176 | 30 | 0 | 1 | 176 | 1 | 176 | 1.18e-112 | 313 | 100 | BAC0137\|dsbB\|sp\|P0A6M2\|DSBB_ECOLI |
| 17458_chromosome | dsbC | *Phytobacter diazotrophicus* | Pd-PT1 | IAIEKF_01348 | BAC0138\|dsbC\|sp\|P0AEG6\|DSBC_ECOLI | 82.278 | 237 | 41 | 1 | 1 | 237 | 1 | 236 | 5,42E-135 | 412 | 100 | BAC0138\|dsbC\|sp\|P0AEG6\|DSBC_ECOLI |
| 17458_chromosome | emmdR | *Phytobacter diazotrophicus* | Pd-PT1 | IAIEKF_05521 | BAC0146\|emmdR\|tr\|D5CJ69\|D5CJ69_ENTC | 89.542 | 459 | 48 | 0 | 1 | 459 | 1 | 459 | 0 | 825 | 99 | BAC0146\|emmdR\|tr\|D5CJ69\|D5CJ69_ENTCC |
| 17458_chromosome | emrA | *Phytobacter diazotrophicus* | Pd-PT1 | IAIEKF_04377 | BAC0147\|emrA\|sp\|P27303\|EMRA_ECOLI | 83.077 | 390 | 66 | 0 | 1 | 390 | 1 | 390 | 0 | 659 | 100 | BAC0147\|emrA\|sp\|P27303\|EMRA_ECOLI |
| 17458_chromosome | emrB | *Phytobacter diazotrophicus* | Pd-PT1 | IAIEKF_04378 | BAC0148\|emrB\|sp\|P0AEJ0\|EMRB_ECOLI | 94.024 | 502 | 30 | 0 | 1 | 502 | 1 | 502 | 0 | 939 | 98 | BAC0148\|emrB\|sp\|P0AEJ0\|EMRB_ECOLI |
| 17458_chromosome | emrD | *Phytobacter diazotrophicus* | Pd-PT1 | IAIEKF_02416 | BAC0149\|emrD\|sp\|P31442\|EMRD_ECOLI | 82.308 | 390 | 69 | 0 | 1 | 390 | 1 | 390 | 0 | 566 | 94 | BAC0149\|emrD\|sp\|P31442\|EMRD_ECOLI |
| 17458_chromosome | emrR | *Phytobacter diazotrophicus* | Pd-PT1 | IAIEKF_04376 | BAC0559\|emrR\|sp\|P0ACR9\|MPRA_ECOLI | 91.429 | 175 | 15 | 0 | 1 | 175 | 1 | 175 | 1,52E-105 | 335 | 99 | BAC0559\|emrR\|sp\|P0ACR9\|MPRA_ECOLI |
| 17458_chromosome | fabI | *Phytobacter diazotrophicus* | Pd-PT1 | IAIEKF_00758 | BAC0156\|fabI\|sp\|P0AEK4\|FABI_ECOLI | 93.893 | 262 | 16 | 0 | 1 | 262 | 1 | 262 | 0 | 510 | 100 | BAC0156\|fabI\|sp\|P0AEK4\|FABI_ECOLI |
| 17458_chromosome | fieF/yiip | *Phytobacter diazotrophicus* | Pd-PT1 | IAIEKF_03575 | BAC0167\|fieF/yiip\|sp\|P69380\|FIEF_ECOLI | 88.356 | 292 | 34 | 0 | 1 | 292 | 1 | 292 | 0 | 516 | 99 | BAC0167\|fieF/yiip\|sp\|P69380\|FIEF_ECOLI |
| 17458_chromosome | glpF | *Phytobacter diazotrophicus* | Pd-PT1 | IAIEKF_03562 | BAC0181\|glpF\|sp\|P0AER0\|GLPF_ECOLI | 89.362 | 282 | 29 | 1 | 1 | 282 | 1 | 281 | 0 | 515 | 100 | BAC0181\|glpF\|sp\|P0AER0\|GLPF_ECOLI |
| 17458_chromosome | ibpA | *Phytobacter diazotrophicus* | Pd-PT1 | IAIEKF_02426 | BAC0194\|ibpA\|sp\|P0C054\|IBPA_ECOLI | 94.161 | 137 | 8 | 0 | 1 | 137 | 1 | 137 | 9,34E-80 | 265 | 100 | BAC0194\|ibpA\|sp\|P0C054\|IBPA_ECOLI |
| 17458_chromosome | ibpB | *Phytobacter diazotrophicus* | Pd-PT1 | IAIEKF_02425 | BAC0195\|ibpB\|sp\|P0C058\|IBPB_ECOLI | 80.986 | 142 | 27 | 0 | 1 | 142 | 1 | 142 | 2,54E-70 | 244 | 100 | BAC0195\|ibpB\|sp\|P0C058\|IBPB_ECOLI |
| 17458_chromosome | iclR | *Phytobacter diazotrophicus* | Pd-PT1 | IAIEKF_02932 | BAC0196\|iclR\|sp\|P16528\|ICLR_ECOLI | 87.591 | 274 | 34 | 0 | 1 | 274 | 1 | 274 | 0 | 497 | 99 | BAC0196\|iclR\|sp\|P16528\|ICLR_ECOLI |
| 17458_chromosome | kexD | *Phytobacter diazotrophicus* | Pd-PT1 | IAIEKF_02259 | BAC0492\|kexD\|tr\|A6TA71\|A6TA71_KLEP7 | 85.921 | 1037 | 146 | 0 | 1 | 1037 | 1 | 1037 | 0 | 1835 | 99 | BAC0492\|kexD\|tr\|A6TA71\|A6TA71_KLEP7 |
| 17458_chromosome | kpnE | *Phytobacter diazotrophicus* | Pd-PT1 | IAIEKF_00648 | BAC0476\|kpnE\|tr\|C4X7Z3\|C4X7Z3_KLEPN | 81.667 | 120 | 22 | 0 | 1 | 120 | 1 | 120 | 1.63e-65 | 189 | 100 | BAC0476\|kpnE\|tr\|C4X7Z3\|C4X7Z3_KLEPN |
| 17458_chromosome | kpnF | *Phytobacter diazotrophicus* | Pd-PT1 | IAIEKF_00647 | BAC0477\|kpnF\|tr\|C4X7Z4\|C4X7Z4_KLEPN | 83.486 | 109 | 18 | 0 | 1 | 109 | 1 | 109 | 6.4e-63 | 182 | 100 | BAC0477\|kpnF\|tr\|C4X7Z4\|C4X7Z4_KLEPN |
| 17458_chromosome | kpnO | *Phytobacter diazotrophicus* | Pd-PT1 | IAIEKF_03150 | BAC0529\|kpnO\|tr\|C4XBC3\|C4XBC3_KLEPN | 82.4 | 375 | 54 | 3 | 1 | 373 | 1 | 365 | 0 | 606 | 100 | BAC0529\|kpnO\|tr\|C4XBC3\|C4XBC3_KLEPN |
| 17458_chromosome | marA | *Phytobacter diazotrophicus* | Pd-PT1 | IAIEKF_02015 | BAC0560\|marA\|sp\|P0ACH5\|MARA_ECOLI | 92.126 | 127 | 10 | 0 | 1 | 127 | 1 | 127 | 2,63E-71 | 245 | 100 | BAC0560\|marA\|sp\|P0ACH5\|MARA_ECOLI |
| 17458_chromosome | marR | *Phytobacter diazotrophicus* | Pd-PT1 | IAIEKF_02014 | BAC0561\|marR\|sp\|P27245\|MARR_ECOLI | 86.806 | 144 | 19 | 0 | 11 | 154 | 1 | 144 | 8.17e-94 | 263 | 94 | BAC0561\|marR\|sp\|P27245\|MARR_ECOLI |
| 17458_chromosome | mdfA/cmr | *Phytobacter diazotrophicus* | Pd-PT1 | IAIEKF_03429 | BAC0208\|mdfA/cmr\|sp\|P0AEY8\|MDFA_ECO | 87.286 | 409 | 52 | 0 | 1 | 409 | 1 | 409 | 0 | 716 | 99 | BAC0208\|mdfA/cmr\|sp\|P0AEY8\|MDFA_ECOL |
| 17458_chromosome | mdtB/yegN | *Phytobacter diazotrophicus* | Pd-PT1 | IAIEKF_01816 | BAC0211\|mdtB/yegN\|sp\|P76398\|MDTB_ECO | 90.192 | 1040 | 102 | 0 | 1 | 1040 | 1 | 1040 | 0 | 1837 | 100 | BAC0211\|mdtB/yegN\|sp\|P76398\|MDTB_ECOI |
| 17458_chromosome | mdtC/yegO | *Phytobacter diazotrophicus* | Pd-PT1 | IAIEKF_01815 | BAC0212\|mdtC/yegO\|sp\|P76399\|MDTC_EC | 89.561 | 1025 | 107 | 0 | 1 | 1025 | 1 | 1025 | 0 | 1819 | 100 | BAC0212\|mdtC/yegO\|sp\|P76399\|MDTC_ECO |
| 17458_chromosome | mdtG/yceE | *Phytobacter diazotrophicus* | Pd-PT1 | IAIEKF_00381 | BAC0215\|mdtG/yceE\|sp\|P25744\|MDTG_EC | 83.168 | 404 | 68 | 0 | 2 | 405 | 5 | 408 | 0 | 660 | 99 | BAC0215\|mdtG/yceE\|sp\|P25744\|MDTG_ECO |
| 17458_chromosome | mdtK/ydhE | *Phytobacter diazotrophicus* | Pd-PT1 | IAIEKF_02157 | BAC0218\|mdtK/ydhE\|sp\|P37340\|MDTK_ECO | 89.278 | 457 | 49 | 0 | 1 | 457 | 1 | 457 | 0 | 814 | 100 | BAC0218\|mdtK/ydhE\|sp\|P37340\|MDTK_ECOI |
| 17458_chromosome | mgtA | *Phytobacter diazotrophicus* | Pd-PT1 | IAIEKF_03240 | BAC0087\|mgtA\|sp\|P0ABB8\|ATMA_ECOLI | 85.128 | 901 | 131 | 1 | 1 | 901 | 1 | 898 | 0 | 1600 | 100 | BAC0087\|mgtA\|sp\|P0ABB8\|ATMA_ECOLI |
| 17458_chromosome | mntH/yfeP | *Phytobacter diazotrophicus* | Pd-PT1 | IAIEKF_03516 | BAC0251\|mntH/yfeP\|sp\|P0A769\|MNTH_ECO | 90.291 | 412 | 40 | 0 | 1 | 412 | 1 | 412 | 0 | 731 | 100 | BAC0251\|mntH/yfeP\|sp\|P0A769\|MNTH_ECOI |
| 17458_chromosome | mntP/yebN | *Phytobacter diazotrophicus* | Pd-PT1 | IAIEKF_04884 | BAC0252\|mntP/yebN\|sp\|P76264\|MNTP_ECO | 82.796 | 186 | 32 | 0 | 1 | 186 | 1 | 186 | 2.72e-113 | 316 | 99 | BAC0252\|mntP/yebN\|sp\|P76264\|MNTP_ECO |
| 17458_chromosome | mntR | *Phytobacter diazotrophicus* | Pd-PT1 | IAIEKF_02704 | BAC0253\|mntR\|sp\|P0A9F1\|MNTR_ECOLI | 89.542 | 153 | 15 | 1 | 1 | 152 | 1 | 153 | 6,73E-81 | 269 | 97 | BAC0253\|mntR\|sp\|P0A9F1\|MNTR_ECOLI |
| 17458_chromosome | modA | *Phytobacter diazotrophicus* | Pd-PT1 | IAIEKF_02646 | BAC0609\|modA\|sp\|P37329\|MODA_ECOLI | 83.529 | 255 | 42 | 0 | 1 | 255 | 1 | 255 | 6.3e-160 | 439 | 99 | BAC0609\|modA\|sp\|P37329\|MODA_ECOLI |
| 17458_chromosome | modB | *Phytobacter diazotrophicus* | Pd-PT1 | IAIEKF_02647 | BAC0610\|modB\|sp\|P0AF01\|MODB_ECOLI | 91.703 | 229 | 19 | 0 | 1 | 229 | 1 | 229 | 1.23e-140 | 388 | 100 | BAC0610\|modB\|sp\|P0AF01\|MODB_ECOLI |
| 17458_chromosome | modC | *Phytobacter diazotrophicus* | Pd-PT1 | IAIEKF_02648 | BAC0611\|modC\|sp\|P09833\|MODC_ECOLI | 85.795 | 352 | 50 | 0 | 1 | 352 | 1 | 352 | 0 | 583 | 100 | BAC0611\|modC\|sp\|P09833\|MODC_ECOLI |
| 17458_chromosome | modE | *Phytobacter diazotrophicus* | Pd-PT1 | IAIEKF_02643 | BAC0608\|modE\|sp\|P0A9G8\|MODE_ECOLI | 82.061 | 262 | 47 | 0 | 1 | 262 | 1 | 262 | 1.69e-141 | 393 | 100 | BAC0608\|modE\|sp\|P0A9G8\|MODE_ECOLI |
| 17458_chromosome | nfsA | *Phytobacter diazotrophicus* | Pd-PT1 | IAIEKF_03445 | BAC0540\|nfsA\|sp\|P17117\|NFSA_ECOLI | 81.667 | 240 | 44 | 0 | 1 | 240 | 1 | 240 | 3,13E-128 | 398 | 100 | BAC0540\|nfsA\|sp\|P17117\|NFSA_ECOLI |
| 17458_chromosome | nikA | *Phytobacter diazotrophicus* | Pd-PT1 | IAIEKF_02800 | BAC0270\|nikA\|sp\|P33590\|NIKA_ECOLI | 80.88 | 523 | 100 | 0 | 1 | 523 | 2 | 524 | 0 | 899 | 100 | BAC0270\|nikA\|sp\|P33590\|NIKA_ECOLI |
| 17458_chromosome | nikB | *Phytobacter diazotrophicus* | Pd-PT1 | IAIEKF_02799 | BAC0271\|nikB\|sp\|P33591\|NIKB_ECOLI | 84.076 | 314 | 50 | 0 | 1 | 314 | 1 | 314 | 0 | 548 | 100 | BAC0271\|nikB\|sp\|P33591\|NIKB_ECOLI |
| 17458_chromosome | nikC | *Phytobacter diazotrophicus* | Pd-PT1 | IAIEKF_02798 | BAC0272\|nikC\|sp\|P0AFA9\|NIKC_ECOLI | 84.477 | 277 | 43 | 0 | 1 | 277 | 1 | 277 | 5.59e-163 | 449 | 100 | BAC0272\|nikC\|sp\|P0AFA9\|NIKC_ECOLI |
| 17458_chromosome | nikR | *Phytobacter diazotrophicus* | Pd-PT1 | IAIEKF_02795 | BAC0275\|nikR\|sp\|P0A6Z6\|NIKR_ECOLI | 81.818 | 132 | 24 | 0 | 1 | 132 | 1 | 132 | 2.55e-68 | 198 | 89 | BAC0275\|nikR\|sp\|P0A6Z6\|NIKR_ECOLI |
| 17458_chromosome | oqxA | *Phytobacter diazotrophicus* | Pd-PT1 | IAIEKF_04841 | BAC0294\|oqxA\|tr\|Q69HW3\|Q69HW3_ECOL | 90.537 | 391 | 37 | 0 | 1 | 391 | 1 | 391 | 0 | 684 | 100 | BAC0294\|oqxA\|tr\|Q69HW3\|Q69HW3_ECOLX |
| 17458_chromosome | oqxB | *Phytobacter diazotrophicus* | Pd-PT1 | IAIEKF_04840 | BAC0295\|oqxB\|tr\|Q69HW2\|Q69HW2_ECOL | 96.952 | 1050 | 32 | 0 | 1 | 1050 | 1 | 1050 | 0 | 2056 | 100 | BAC0295\|oqxB\|tr\|Q69HW2\|Q69HW2_ECOLX |
| 17458_chromosome | ostA/lptD | *Phytobacter diazotrophicus* | Pd-PT1 | IAIEKF_05421 | BAC0296\|ostA/lptD\|sp\|P31554\|LPTD_ECOLI | 82.398 | 784 | 134 | 3 | 9 | 788 | 1 | 784 | 0 | 1366 | 99 | BAC0296\|ostA/lptD\|sp\|P31554\|LPTD_ECOLI |
| 17458_chromosome | oxyRkp | *Phytobacter diazotrophicus* | Pd-PT1 | IAIEKF_03525 | BAC0536\|oxyRkp\|tr\|C4WZN6\|C4WZN6_KLE | 97.705 | 305 | 7 | 0 | 1 | 305 | 1 | 305 | 0 | 611 | 100 | BAC0536\|oxyRkp\|tr\|C4WZN6\|C4WZN6_KLEP |
| 17458_chromosome | pcoA | *Phytobacter diazotrophicus* | Pd-PT1 | IAIEKF_01754 | BAC0303\|pcoA\|sp\|Q47452\|PCOA_ECOLX | 100 | 605 | 0 | 0 | 1 | 605 | 1 | 605 | 0 | 1255 | 100 | BAC0303\|pcoA\|sp\|Q47452\|PCOA_ECOLX |
| 17458_chromosome | pcoB | *Phytobacter diazotrophicus* | Pd-PT1 | IAIEKF_01755 | BAC0304\|pcoB\|sp\|Q47453\|PCOB_ECOLX | 100 | 296 | 0 | 0 | 3 | 298 | 1 | 296 | 0 | 609 | 99 | BAC0304\|pcoB\|sp\|Q47453\|PCOB_ECOLX |
| 17458_chromosome | pcoC | *Phytobacter diazotrophicus* | Pd-PT1 | IAIEKF_01756 | BAC0305\|pcoC\|sp\|Q47454\|PCOC_ECOLX | 100 | 126 | 0 | 0 | 1 | 126 | 1 | 126 | 1,04E-75 | 256 | 100 | BAC0305\|pcoC\|sp\|Q47454\|PCOC_ECOLX |
| 17458_chromosome | pcoD | *Phytobacter diazotrophicus* | Pd-PT1 | IAIEKF_01757 | BAC0306\|pcoD\|sp\|Q47455\|PCOD_ECOLX | 99.676 | 309 | 1 | 0 | 1 | 309 | 1 | 309 | 0 | 611 | 100 | BAC0306\|pcoD\|sp\|Q47455\|PCOD_ECOLX |
| 17458_chromosome | pcoE | *Phytobacter diazotrophicus* | Pd-PT1 | IAIEKF_01760 | BAC0307\|pcoE\|sp\|Q47459\|PCOE_ECOLX | 90.972 | 144 | 13 | 0 | 1 | 144 | 1 | 144 | 1.94e-83 | 237 | 100 | BAC0307\|pcoE\|sp\|Q47459\|PCOE_ECOLX |
| 17458_chromosome | pcoR | *Phytobacter diazotrophicus* | Pd-PT1 | IAIEKF_01758 | BAC0308\|pcoR\|sp\|Q47456\|PCOR_ECOLX | 99.558 | 226 | 1 | 0 | 1 | 226 | 1 | 226 | 4.31e-167 | 455 | 100 | BAC0308\|pcoR\|sp\|Q47456\|PCOR_ECOLX |
| 17458_chromosome | pcoS | *Phytobacter diazotrophicus* | Pd-PT1 | IAIEKF_01759 | BAC0309\|pcoS\|sp\|Q47457\|PCOS_ECOLX | 98.712 | 466 | 6 | 0 | 1 | 466 | 1 | 466 | 0 | 945 | 100 | BAC0309\|pcoS\|sp\|Q47457\|PCOS_ECOLX |
| 17458_chromosome | phoB | *Phytobacter diazotrophicus* | Pd-PT1 | IAIEKF_00462 | BAC0530\|phoB\|tr\|C4X6T6\|C4X6T6_KLEPN | 90.991 | 222 | 20 | 0 | 1 | 222 | 15 | 236 | 3,26E-136 | 417 | 99 | BAC0530\|phoB\|tr\|C4X6T6\|C4X6T6_KLEPN |
| 17458_chromosome | phoR | *Phytobacter diazotrophicus* | Pd-PT1 | IAIEKF_00461 | BAC0531\|phoR\|tr\|C4X6T5\|C4X6T5_KLEPN | 81.59 | 478 | 87 | 1 | 1 | 477 | 5 | 482 | 0 | 827 | 99 | BAC0531\|phoR\|tr\|C4X6T5\|C4X6T5_KLEPN |
| 17458_chromosome | pitA | *Phytobacter diazotrophicus* | Pd-PT1 | IAIEKF_02638 | BAC0312\|pitA\|sp\|P0AFJ7\|PITA_ECOLI | 85.972 | 499 | 69 | 1 | 1 | 498 | 1 | 499 | 0 | 844 | 100 | BAC0312\|pitA\|sp\|P0AFJ7\|PITA_ECOLI |
| 17458_chromosome | pstA | *Phytobacter diazotrophicus* | Pd-PT1 | IAIEKF_02456 | BAC0315\|pstA\|sp\|P07654\|PSTA_ECOLI | 91.525 | 295 | 25 | 0 | 1 | 295 | 1 | 295 | 0 | 544 | 100 | BAC0315\|pstA\|sp\|P07654\|PSTA_ECOLI |
| 17458_chromosome | pstB | *Phytobacter diazotrophicus* | Pd-PT1 | IAIEKF_02455 | BAC0316\|pstB\|sp\|P0AAH0\|PSTB_ECOLI | 97.276 | 257 | 7 | 0 | 1 | 257 | 1 | 257 | 0 | 526 | 100 | BAC0316\|pstB\|sp\|P0AAH0\|PSTB_ECOLI |
| 17458_chromosome | pstC | *Phytobacter diazotrophicus* | Pd-PT1 | IAIEKF_02457 | BAC0317\|pstC\|sp\|P0AGH8\|PSTC_ECOLI | 94.984 | 319 | 16 | 0 | 1 | 319 | 1 | 319 | 0 | 594 | 100 | BAC0317\|pstC\|sp\|P0AGH8\|PSTC_ECOLI |
| 17458_chromosome | pstS | *Phytobacter diazotrophicus* | Pd-PT1 | IAIEKF_02458 | BAC0318\|pstS\|sp\|P0AG82\|PSTS_ECOLI | 87.861 | 346 | 42 | 0 | 1 | 346 | 1 | 346 | 0 | 602 | 100 | BAC0318\|pstS\|sp\|P0AG82\|PSTS_ECOLI |
| 17458_chromosome | rcnR/yohL | *Phytobacter diazotrophicus* | Pd-PT1 | IAIEKF_04044 | BAC0332\|rcnR/yohL\|sp\|P64530\|RCNR_ECO | 87.778 | 90 | 11 | 0 | 1 | 90 | 1 | 90 | 2,23E-39 | 161 | 100 | BAC0332\|rcnR/yohL\|sp\|P64530\|RCNR_ECOL |
| 17458_chromosome | robA | *Phytobacter diazotrophicus* | Pd-PT1 | IAIEKF_05489 | BAC0334\|robA\|sp\|P0ACI0\|ROB_ECOLI | 81.315 | 289 | 54 | 0 | 1 | 289 | 1 | 289 | 2,26E-164 | 494 | 100 | BAC0334\|robA\|sp\|P0ACI0\|ROB_ECOLI |
| 17458_chromosome | rpoS | *Phytobacter diazotrophicus* | Pd-PT1 | IAIEKF_04342 | BAC0335\|rpoS\|sp\|P35540\|RPOS_SHIFL | 98.788 | 330 | 4 | 0 | 1 | 330 | 1 | 330 | 0 | 652 | 100 | BAC0335\|rpoS\|sp\|P35540\|RPOS_SHIFL |
| 17458_chromosome | silA | *Phytobacter diazotrophicus* | Pd-PT1 | IAIEKF_01747 | BAC0341\|silA\|sp\|Q9ZHC9\|SILA_SALTM | 99.332 | 1048 | 7 | 0 | 1 | 1048 | 1 | 1048 | 0 | 2106 | 100 | BAC0341\|silA\|sp\|Q9ZHC9\|SILA_SALTM |
| 17458_chromosome | silB | *Phytobacter diazotrophicus* | Pd-PT1 | IAIEKF_01746 | BAC0342\|silB\|sp\|Q9ZHD0\|SILB_SALTM | 96.279 | 430 | 16 | 0 | 1 | 430 | 1 | 430 | 0 | 858 | 100 | BAC0342\|silB\|sp\|Q9ZHD0\|SILB_SALTM |
| 17458_chromosome | silC | *Phytobacter diazotrophicus* | Pd-PT1 | IAIEKF_01744 | BAC0343\|silC\|sp\|Q9ZHD2\|SILC_SALTM | 96.746 | 461 | 15 | 0 | 1 | 461 | 1 | 461 | 0 | 908 | 100 | BAC0343\|silC\|sp\|Q9ZHD2\|SILC_SALTM |
| 17458_chromosome | silE | *Phytobacter diazotrophicus* | Pd-PT1 | IAIEKF_01741 | BAC0344\|silE\|sp\|Q9Z4N3\|SILE_SALTM | 80.42 | 143 | 28 | 0 | 1 | 143 | 1 | 143 | 1.19e-84 | 239 | 100 | BAC0344\|silE\|sp\|Q9Z4N3\|SILE_SALTM |
| 17458_chromosome | silF | *Phytobacter diazotrophicus* | Pd-PT1 | IAIEKF_01745 | tr\|R4WBT7\|R4WBT7_KLEPN | 97.436 | 117 | 3 | 0 | 1 | 117 | 1 | 117 | 1.37e-82 | 232 | 100 | tr\|R4WBT7\|R4WBT7_KLEPN |
| 17458_chromosome | silP | *Phytobacter diazotrophicus* | Pd-PT1 | IAIEKF_01749 | BAC0346\|silP\|sp\|Q9ZHC7\|SILP_SALTM | 98.157 | 814 | 14 | 1 | 1 | 813 | 11 | 824 | 0 | 1625 | 100 | BAC0346\|silP\|sp\|Q9ZHC7\|SILP_SALTM |
| 17458_chromosome | silR | *Phytobacter diazotrophicus* | Pd-PT1 | IAIEKF_01743 | BAC0347\|silR\|sp\|Q9ZHD3\|SILR_SALTM | 92.982 | 228 | 14 | 2 | 1 | 226 | 1 | 228 | 1,07E-136 | 419 | 100 | BAC0347\|silR\|sp\|Q9ZHD3\|SILR_SALTM |
| 17458_chromosome | silS | *Phytobacter diazotrophicus* | Pd-PT1 | IAIEKF_01742 | BAC0348\|silS\|sp\|Q9ZHD4\|SILS_SALTM | 92.713 | 494 | 32 | 3 | 1 | 490 | 1 | 494 | 0 | 922 | 99 | BAC0348\|silS\|sp\|Q9ZHD4\|SILS_SALTM |
| 17458_chromosome | smdA | *Phytobacter diazotrophicus* | Pd-PT1 | IAIEKF_04263 | BAC0353\|smdA\|tr\|A7VN01\|A7VN01_SERMA | 81.261 | 587 | 110 | 0 | 1 | 587 | 1 | 587 | 0 | 951 | 100 | BAC0353\|smdA\|tr\|A7VN01\|A7VN01_SERMA |
| 17458_chromosome | sodA | *Phytobacter diazotrophicus* | Pd-PT1 | IAIEKF_03582 | BAC0368\|sodA\|sp\|P00448\|SODM_ECOLI | 97.087 | 206 | 6 | 0 | 1 | 206 | 1 | 206 | 1,32E-136 | 417 | 100 | BAC0368\|sodA\|sp\|P00448\|SODM_ECOLI |
| 17458_chromosome | sodB | *Phytobacter diazotrophicus* | Pd-PT1 | IAIEKF_02168 | BAC0707\|sodB\|sp\|P0AGD3\|SODF_ECOLI | 90.674 | 193 | 18 | 0 | 1 | 193 | 1 | 193 | 2,05E-117 | 367 | 100 | BAC0707\|sodB\|sp\|P0AGD3\|SODF_ECOLI |
| 17458_chromosome | soxR | *Phytobacter diazotrophicus* | Pd-PT1 | IAIEKF_02870 | BAC0370\|soxR\|sp\|P0ACS2\|SOXR_ECOLI | 88.816 | 152 | 17 | 0 | 1 | 152 | 1 | 152 | 7,89E-86 | 281 | 100 | BAC0370\|soxR\|sp\|P0ACS2\|SOXR_ECOLI |
| 17458_chromosome | soxS | *Phytobacter diazotrophicus* | Pd-PT1 | IAIEKF_02871 | BAC0371\|soxS\|sp\|P0A9E2\|SOXS_ECOLI | 90.476 | 105 | 10 | 0 | 1 | 105 | 1 | 105 | 3.8e-69 | 197 | 98 | BAC0371\|soxS\|sp\|P0A9E2\|SOXS_ECOLI |
| 17458_chromosome | sugE | *Phytobacter diazotrophicus* | Pd-PT1 | IAIEKF_00617 | BAC0378\|sugE\|sp\|P69937\|SUGE_ECOLI | 87.5 | 104 | 13 | 0 | 1 | 104 | 1 | 104 | 3.32e-59 | 172 | 99 | BAC0378\|sugE\|sp\|P69937\|SUGE_ECOLI |
| 17458_chromosome | tolC | *Phytobacter diazotrophicus* | Pd-PT1 | IAIEKF_03753 | BAC0393\|tolC\|sp\|P02930\|TOLC_ECOLI | 86.57 | 484 | 61 | 2 | 1 | 480 | 1 | 484 | 0 | 825 | 99 | BAC0393\|tolC\|sp\|P02930\|TOLC_ECOLI |
| 17458_chromosome | ychH | *Phytobacter diazotrophicus* | Pd-PT1 | IAIEKF_04419 | BAC0434\|ychH\|sp\|P0AB49\|YCHH_ECOLI | 88.043 | 92 | 10 | 1 | 1 | 91 | 1 | 92 | 9,57E-32 | 140 | 100 | BAC0434\|ychH\|sp\|P0AB49\|YCHH_ECOLI |
| 17458_chromosome | yieF | *Phytobacter diazotrophicus* | Pd-PT1 | IAIEKF_02448 | BAC0541\|yieF\|sp\|P0AGE6\|YIEF_ECOLI | 86.631 | 187 | 25 | 0 | 1 | 187 | 1 | 187 | 2.32e-122 | 338 | 99 | BAC0541\|yieF\|sp\|P0AGE6\|YIEF_ECOLI |

| | | | | | | | | | | | | | | | | | |
|---|---|---|---|---|---|---|---|---|---|---|---|---|---|---|---|---|---|
| 17458_chromosome | zntR/yhdM | *Phytobacter diazotrophicus* | Pd-PT1 | IAIEKF_01065 | BAC0462\|zntR/yhdM\|sp\|P0ACS5\|ZNTR_EC | 86.861 | 137 | 18 | 0 | 1 | 137 | 1 | 137 | 9.85e-90 | 252 | 99 | BAC0462\|zntR/yhdM\|sp\|P0ACS5\|ZNTR_ECO |
| 17458_chromosome | znuB/yebI | *Phytobacter diazotrophicus* | Pd-PT1 | IAIEKF_04929 | BAC0464\|znuB/yebI\|sp\|P39832\|ZNUB_ECO | 93.103 | 261 | 18 | 0 | 1 | 261 | 1 | 261 | 2,35E-158 | 476 | 100 | BAC0464\|znuB/yebI\|sp\|P39832\|ZNUB_ECOL |
| 17458_chromosome | znuC/yebM | *Phytobacter diazotrophicus* | Pd-PT1 | IAIEKF_04928 | BAC0465\|znuC/yebM\|sp\|P0A9X1\|ZNUC_EC | 88 | 250 | 30 | 0 | 1 | 250 | 1 | 250 | 2,53E-148 | 450 | 99 | BAC0465\|znuC/yebM\|sp\|P0A9X1\|ZNUC_ECO |
| 17458_chromosome | zraR/hydH | *Phytobacter diazotrophicus* | Pd-PT1 | IAIEKF_00856 | BAC0467\|zraR/hydH\|sp\|P14375\|ZRAR_ECO | 83.296 | 443 | 72 | 1 | 1 | 443 | 1 | 441 | 0 | 745 | 100 | BAC0467\|zraR/hydH\|sp\|P14375\|ZRAR_ECOL |
| 17458_chromosome | zupT/ygiE | *Phytobacter diazotrophicus* | Pd-PT1 | IAIEKF_03757 | BAC0469\|zupT/ygiE\|sp\|P0A8H3\|ZUPT_ECO | 88.803 | 259 | 27 | 1 | 1 | 259 | 1 | 257 | 9,00E-142 | 431 | 100 | BAC0469\|zupT/ygiE\|sp\|P0A8H3\|ZUPT_ECOL |
| 17458_chromosome | zur/yjbK | *Phytobacter diazotrophicus* | Pd-PT1 | IAIEKF_02891 | BAC0470\|zur/yjbK\|sp\|P0AC51\|ZUR_ECOLI | 88.304 | 171 | 20 | 0 | 1 | 171 | 1 | 171 | 2.17e-114 | 317 | 100 | BAC0470\|zur/yjbK\|sp\|P0AC51\|ZUR_ECOLI |
| 17496_chromosome | acrA | *Phytobacter ursingii* | Pu-PT2 | JBPPJJ_04174 | BAC0005\|acrA\|sp\|P0AE06\|ACRA_ECOLI | 84.461 | 399 | 60 | 1 | 1 | 399 | 1 | 397 | 0 | 647 | 100 | BAC0005\|acrA\|sp\|P0AE06\|ACRA_ECOLI |
| 17496_chromosome | acrB | *Phytobacter ursingii* | Pu-PT2 | JBPPJJ_04175 | BAC0006\|acrB\|sp\|P31224\|ACRB_ECOLI | 89.514 | 1049 | 110 | 0 | 1 | 1049 | 1 | 1049 | 0 | 1915 | 100 | BAC0006\|acrB\|sp\|P31224\|ACRB_ECOLI |
| 17496_chromosome | acrD | *Phytobacter ursingii* | Pu-PT2 | JBPPJJ_01585 | BAC0563\|acrD\|tr\|Q8ZN77\|Q8ZN77_SALTY | 90.628 | 1035 | 97 | 0 | 1 | 1035 | 1 | 1035 | 0 | 1943 | 99 | BAC0563\|acrD\|tr\|Q8ZN77\|Q8ZN77_SALTY |
| 17496_chromosome | actP/yjcG | *Phytobacter ursingii* | Pu-PT2 | JBPPJJ_05062 | BAC0564\|actP/yjcG\|sp\|P32705\|ACTP_ECOL | 91.075 | 549 | 49 | 0 | 1 | 549 | 1 | 549 | 0 | 1011 | 100 | BAC0564\|actP/yjcG\|sp\|P32705\|ACTP_ECOLI |
| 17496_chromosome | arsA | *Phytobacter ursingii* | Pu-PT2 | JBPPJJ_02323 | BAC0571\|arsA\|sp\|O50593\|ARSA_ACIMA | 93.986 | 582 | 35 | 0 | 1 | 582 | 1 | 582 | 0 | 1121 | 99 | BAC0571\|arsA\|sp\|O50593\|ARSA_ACIMA |
| 17496_chromosome | arsB | *Phytobacter ursingii* | Pu-PT2 | JBPPJJ_00926 | BAC0578\|arsB\|tr\|O50594\|O50594_ACIMU | 87.383 | 428 | 54 | 0 | 1 | 428 | 1 | 428 | 0 | 726 | 99 | BAC0578\|arsB\|tr\|O50594\|O50594_ACIMU |
| 17496_chromosome | arsB | *Phytobacter ursingii* | Pu-PT2 | JBPPJJ_02324 | BAC0578\|arsB\|tr\|O50594\|O50594_ACIMU | 96.27 | 429 | 16 | 0 | 1 | 429 | 1 | 429 | 0 | 798 | 100 | BAC0578\|arsB\|tr\|O50594\|O50594_ACIMU |
| 17496_chromosome | arsC | *Phytobacter ursingii* | Pu-PT2 | JBPPJJ_00925 | BAC0582\|arsC\|sp\|P08692\|ARSC1_ECOLX | 84.286 | 140 | 22 | 0 | 1 | 140 | 1 | 140 | 4,57E-73 | 251 | 99 | BAC0582\|arsC\|sp\|P08692\|ARSC1_ECOLX |
| 17496_chromosome | arsC | *Phytobacter ursingii* | Pu-PT2 | JBPPJJ_02325 | BAC0584\|arsC\|sp\|O50595\|ARSC_ACIMA | 95.035 | 141 | 7 | 0 | 1 | 141 | 1 | 141 | 5.36e-100 | 278 | 100 | BAC0584\|arsC\|sp\|O50595\|ARSC_ACIMA |
| 17496_chromosome | arsD | *Phytobacter ursingii* | Pu-PT2 | JBPPJJ_02322 | BAC0587\|arsD\|sp\|P52148\|ARSD2_ECOLX | 91.667 | 120 | 10 | 0 | 1 | 120 | 1 | 120 | 6.37e-83 | 233 | 100 | BAC0587\|arsD\|sp\|P52148\|ARSD2_ECOLX |
| 17496_chromosome | arsR | *Phytobacter ursingii* | Pu-PT2 | JBPPJJ_02321 | BAC0591\|arsR\|sp\|P52144\|ARSR2_ECOLX | 89.474 | 114 | 12 | 0 | 3 | 116 | 4 | 117 | 1,83E-57 | 209 | 98 | BAC0591\|arsR\|sp\|P52144\|ARSR2_ECOLX |
| 17496_chromosome | baeR | *Phytobacter ursingii* | Pu-PT2 | JBPPJJ_01903 | BAC0039\|baeR\|sp\|P69228\|BAER_ECOLI | 93.333 | 240 | 16 | 0 | 1 | 240 | 1 | 240 | 1,82E-151 | 457 | 100 | BAC0039\|baeR\|sp\|P69228\|BAER_ECOLI |
| 17496_chromosome | bcr | *Phytobacter ursingii* | Pu-PT2 | JBPPJJ_01801 | BAC0041\|bcr\|sp\|P28246\|BCR_ECOLI | 86.364 | 396 | 54 | 0 | 1 | 396 | 1 | 396 | 0 | 663 | 99 | BAC0041\|bcr\|sp\|P28246\|BCR_ECOLI |
| 17496_chromosome | bhsA/ycfR/com | *Phytobacter ursingii* | Pu-PT2 | JBPPJJ_03288 | BAC0049\|bhsA/ycfR/comC\|sp\|P0AB40\|BHSA | 81.176 | 85 | 16 | 0 | 1 | 85 | 1 | 85 | 8.06e-48 | 142 | 100 | BAC0049\|bhsA/ycfR/comC\|sp\|P0AB40\|BHSA_ |
| 17496_chromosome | copA | *Phytobacter ursingii* | Pu-PT2 | JBPPJJ_04152 | BAC0725\|copA\|sp\|Q59385\|COPA_ECOLI | 85.132 | 834 | 123 | 1 | 1 | 833 | 1 | 834 | 0 | 1400 | 100 | BAC0725\|copA\|sp\|Q59385\|COPA_ECOLI |
| 17496_chromosome | corA | *Phytobacter ursingii* | Pu-PT2 | JBPPJJ_05224 | BAC0641\|corA\|sp\|P0A2R8\|CORA_SALTY | 95.253 | 316 | 15 | 0 | 1 | 316 | 1 | 316 | 0 | 616 | 100 | BAC0641\|corA\|sp\|P0A2R8\|CORA_SALTY |
| 17496_chromosome | corC | *Phytobacter ursingii* | Pu-PT2 | JBPPJJ_03875 | BAC0088\|corC\|sp\|P0A2L3\|CORC_SALTY | 93.836 | 292 | 17 | 1 | 1 | 291 | 1 | 292 | 0 | 528 | 100 | BAC0088\|corC\|sp\|P0A2L3\|CORC_SALTY |
| 17496_chromosome | corD | *Phytobacter ursingii* | Pu-PT2 | JBPPJJ_04588 | BAC0644\|corD\|sp\|Q56017\|APAG_SALTY | 85.6 | 125 | 18 | 0 | 1 | 125 | 1 | 125 | 1,25E-61 | 221 | 100 | BAC0644\|corD\|sp\|Q56017\|APAG_SALTY |
| 17496_chromosome | cpxA | *Phytobacter ursingii* | Pu-PT2 | JBPPJJ_05348 | BAC0532\|cpxA\|tr\|C4WZK5\|C4WZK5_KLEPN | 94.311 | 457 | 26 | 0 | 1 | 457 | 1 | 457 | 0 | 819 | 100 | BAC0532\|cpxA\|tr\|C4WZK5\|C4WZK5_KLEPN |
| 17496_chromosome | cpxR | *Phytobacter ursingii* | Pu-PT2 | JBPPJJ_05347 | BAC0533\|cpxR\|tr\|C4WZK6\|C4WZK6_KLEPN | 96.121 | 232 | 9 | 0 | 1 | 232 | 1 | 232 | 4.62e-155 | 425 | 100 | BAC0533\|cpxR\|tr\|C4WZK6\|C4WZK6_KLEPN |
| 17496_chromosome | cueR/ybbI | *Phytobacter ursingii* | Pu-PT2 | JBPPJJ_04151 | BAC0105\|cueR/ybbI\|sp\|P0A9G4\|CUER_ECO | 85.075 | 134 | 20 | 0 | 1 | 134 | 1 | 134 | 9,91E-72 | 244 | 96 | BAC0105\|cueR/ybbI\|sp\|P0A9G4\|CUER_ECO |
| 17496_chromosome | cutE/lnt | *Phytobacter ursingii* | Pu-PT2 | JBPPJJ_03876 | BAC0115\|cutE/lnt\|sp\|P23930\|LNT_ECOLI | 83.953 | 511 | 82 | 0 | 1 | 511 | 1 | 511 | 0 | 887 | 99 | BAC0115\|cutE/lnt\|sp\|P23930\|LNT_ECOLI |
| 17496_chromosome | dsbA | *Phytobacter ursingii* | Pu-PT2 | JBPPJJ_05418 | BAC0136\|dsbA\|sp\|P0AEG4\|DSBA_ECOLI | 81.25 | 208 | 38 | 1 | 1 | 207 | 1 | 208 | 5.04e-131 | 362 | 100 | BAC0136\|dsbA\|sp\|P0AEG4\|DSBA_ECOLI |
| 17496_chromosome | dsbB | *Phytobacter ursingii* | Pu-PT2 | JBPPJJ_02224 | BAC0137\|dsbB\|sp\|P0A6M2\|DSBB_ECOLI | 81.818 | 176 | 32 | 0 | 1 | 176 | 1 | 176 | 2.84e-111 | 310 | 100 | BAC0137\|dsbB\|sp\|P0A6M2\|DSBB_ECOLI |
| 17496_chromosome | dsbC | *Phytobacter ursingii* | Pu-PT2 | JBPPJJ_01069 | BAC0138\|dsbC\|sp\|P0AEG6\|DSBC_ECOLI | 81.435 | 237 | 43 | 1 | 1 | 237 | 1 | 236 | 4.6e-150 | 413 | 100 | BAC0138\|dsbC\|sp\|P0AEG6\|DSBC_ECOLI |
| 17496_chromosome | emmdR | *Phytobacter ursingii* | Pu-PT2 | JBPPJJ_03464 | BAC0146\|emmdR\|tr\|D5CJ69\|D5CJ69_ENTC | 89.542 | 459 | 48 | 0 | 1 | 459 | 1 | 459 | 0 | 825 | 99 | BAC0146\|emmdR\|tr\|D5CJ69\|D5CJ69_ENTCC |
| 17496_chromosome | emrA | *Phytobacter ursingii* | Pu-PT2 | JBPPJJ_01311 | BAC0147\|emrA\|sp\|P27303\|EMRA_ECOLI | 83.077 | 390 | 66 | 0 | 1 | 390 | 1 | 390 | 0 | 660 | 100 | BAC0147\|emrA\|sp\|P27303\|EMRA_ECOLI |
| 17496_chromosome | emrB | *Phytobacter ursingii* | Pu-PT2 | JBPPJJ_01310 | BAC0148\|emrB\|sp\|P0AEJ0\|EMRB_ECOLI | 93.625 | 502 | 32 | 0 | 1 | 502 | 1 | 502 | 0 | 938 | 98 | BAC0148\|emrB\|sp\|P0AEJ0\|EMRB_ECOLI |
| 17496_chromosome | emrD | *Phytobacter ursingii* | Pu-PT2 | JBPPJJ_00030 | BAC0149\|emrD\|sp\|P31442\|EMRD_ECOLI | 82.741 | 394 | 67 | 1 | 1 | 394 | 1 | 393 | 0 | 570 | 95 | BAC0149\|emrD\|sp\|P31442\|EMRD_ECOLI |
| 17496_chromosome | emrR | *Phytobacter ursingii* | Pu-PT2 | JBPPJJ_01312 | BAC0559\|emrR\|sp\|P0ACR9\|MPRA_ECOLI | 90.857 | 175 | 16 | 0 | 1 | 175 | 1 | 175 | 4.55e-121 | 334 | 99 | BAC0559\|emrR\|sp\|P0ACR9\|MPRA_ECOLI |
| 17496_chromosome | fabI | *Phytobacter ursingii* | Pu-PT2 | JBPPJJ_02584 | BAC0156\|fabI\|sp\|P0AEK4\|FABI_ECOLI | 93.893 | 262 | 16 | 0 | 1 | 262 | 1 | 262 | 0 | 510 | 100 | BAC0156\|fabI\|sp\|P0AEK4\|FABI_ECOLI |
| 17496_chromosome | fieF/yiip | *Phytobacter ursingii* | Pu-PT2 | JBPPJJ_05345 | BAC0167\|fieF/yiip\|sp\|P69380\|FIEF_ECOLI | 87.671 | 292 | 36 | 0 | 1 | 292 | 1 | 292 | 0 | 516 | 99 | BAC0167\|fieF/yiip\|sp\|P69380\|FIEF_ECOLI |
| 17496_chromosome | glpF | *Phytobacter ursingii* | Pu-PT2 | JBPPJJ_05000 | BAC0181\|glpF\|sp\|P0AER0\|GLPF_ECOLI | 92.308 | 78 | 6 | 0 | 1 | 78 | 1 | 78 | 2.81e-47 | 147 | 94 | BAC0181\|glpF\|sp\|P0AER0\|GLPF_ECOLI |
| 17496_chromosome | glpF | *Phytobacter ursingii* | Pu-PT2 | JBPPJJ_05332 | BAC0181\|glpF\|sp\|P0AER0\|GLPF_ECOLI | 89.362 | 282 | 29 | 1 | 1 | 282 | 1 | 281 | 0 | 515 | 100 | BAC0181\|glpF\|sp\|P0AER0\|GLPF_ECOLI |
| 17496_chromosome | ibpA | *Phytobacter ursingii* | Pu-PT2 | JBPPJJ_00018 | BAC0194\|ibpA\|sp\|P0C054\|IBPA_ECOLI | 94.161 | 137 | 8 | 0 | 1 | 137 | 1 | 137 | 1.9e-95 | 266 | 100 | BAC0194\|ibpA\|sp\|P0C054\|IBPA_ECOLI |
| 17496_chromosome | ibpB | *Phytobacter ursingii* | Pu-PT2 | JBPPJJ_00019 | BAC0195\|ibpB\|sp\|P0C058\|IBPB_ECOLI | 80.986 | 142 | 27 | 0 | 1 | 142 | 1 | 142 | 5,01E-70 | 243 | 100 | BAC0195\|ibpB\|sp\|P0C058\|IBPB_ECOLI |
| 17496_chromosome | iclR | *Phytobacter ursingii* | Pu-PT2 | JBPPJJ_05128 | BAC0196\|iclR\|sp\|P16528\|ICLR_ECOLI | 87.591 | 274 | 34 | 0 | 1 | 274 | 1 | 274 | 0 | 496 | 99 | BAC0196\|iclR\|sp\|P16528\|ICLR_ECOLI |
| 17496_chromosome | kexD | *Phytobacter ursingii* | Pu-PT2 | JBPPJJ_03028 | BAC0492\|kexD\|tr\|A6TA71\|A6TA71_KLEP7 | 86.307 | 1037 | 142 | 0 | 1 | 1037 | 1 | 1037 | 0 | 1838 | 99 | BAC0492\|kexD\|tr\|A6TA71\|A6TA71_KLEP7 |
| 17496_chromosome | kpnE | *Phytobacter ursingii* | Pu-PT2 | JBPPJJ_02942 | BAC0476\|kpnE\|tr\|C4X7Z3\|C4X7Z3_KLEPN | 81.667 | 120 | 22 | 0 | 1 | 120 | 1 | 120 | 7.34e-65 | 188 | 100 | BAC0476\|kpnE\|tr\|C4X7Z3\|C4X7Z3_KLEPN |
| 17496_chromosome | kpnF | *Phytobacter ursingii* | Pu-PT2 | JBPPJJ_02941 | BAC0477\|kpnF\|tr\|C4X7Z4\|C4X7Z4_KLEPN | 82.569 | 109 | 19 | 0 | 1 | 109 | 1 | 109 | 1.02e-61 | 179 | 100 | BAC0477\|kpnF\|tr\|C4X7Z4\|C4X7Z4_KLEPN |
| 17496_chromosome | kpnO | *Phytobacter ursingii* | Pu-PT2 | JBPPJJ_01784 | BAC0529\|kpnO\|tr\|C4XBC3\|C4XBC3_KLEPN | 81.333 | 375 | 58 | 3 | 1 | 373 | 1 | 365 | 0 | 603 | 100 | BAC0529\|kpnO\|tr\|C4XBC3\|C4XBC3_KLEPN |
| 17496_chromosome | marA | *Phytobacter ursingii* | Pu-PT2 | JBPPJJ_02864 | BAC0560\|marA\|sp\|P0ACH5\|MARA_ECOLI | 92.126 | 127 | 10 | 0 | 1 | 127 | 1 | 127 | 2,63E-71 | 245 | 100 | BAC0560\|marA\|sp\|P0ACH5\|MARA_ECOLI |
| 17496_chromosome | marR | *Phytobacter ursingii* | Pu-PT2 | JBPPJJ_02863 | BAC0561\|marR\|sp\|P27245\|MARR_ECOLI | 87.5 | 144 | 18 | 0 | 11 | 154 | 1 | 144 | 5,68E-79 | 266 | 94 | BAC0561\|marR\|sp\|P27245\|MARR_ECOLI |
| 17496_chromosome | mdfA/cmr | *Phytobacter ursingii* | Pu-PT2 | JBPPJJ_03685 | BAC0208\|mdfA/cmr\|sp\|P0AEY8\|MDFA_ECO | 86.308 | 409 | 56 | 0 | 1 | 409 | 1 | 409 | 0 | 713 | 99 | BAC0208\|mdfA/cmr\|sp\|P0AEY8\|MDFA_ECOL |
| 17496_chromosome | mdtB/yegN | *Phytobacter ursingii* | Pu-PT2 | JBPPJJ_01907 | BAC0211\|mdtB/yegN\|sp\|P76398\|MDTB_ECO | 89.808 | 1040 | 106 | 0 | 1 | 1040 | 1 | 1040 | 0 | 1830 | 100 | BAC0211\|mdtB/yegN\|sp\|P76398\|MDTB_ECO |
| 17496_chromosome | mdtC/yegO | *Phytobacter ursingii* | Pu-PT2 | JBPPJJ_01906 | BAC0212\|mdtC/yegO\|sp\|P76399\|MDTC_EC | 90.049 | 1025 | 102 | 0 | 1 | 1025 | 1 | 1025 | 0 | 1827 | 100 | BAC0212\|mdtC/yegO\|sp\|P76399\|MDTC_ECO |
| 17496_chromosome | mdtG/yceE | *Phytobacter ursingii* | Pu-PT2 | JBPPJJ_03350 | BAC0215\|mdtG/yceE\|sp\|P25744\|MDTG_EC | 84.328 | 402 | 60 | 1 | 2 | 403 | 5 | 403 | 0 | 660 | 98 | BAC0215\|mdtG/yceE\|sp\|P25744\|MDTG_ECO |
| 17496_chromosome | mdtK/ydhE | *Phytobacter ursingii* | Pu-PT2 | JBPPJJ_03125 | BAC0218\|mdtK/ydhE\|sp\|P37340\|MDTK_ECO | 88.84 | 457 | 51 | 0 | 1 | 457 | 1 | 457 | 0 | 811 | 100 | BAC0218\|mdtK/ydhE\|sp\|P37340\|MDTK_ECO |
| 17496_chromosome | mgtA | *Phytobacter ursingii* | Pu-PT2 | JBPPJJ_04831 | BAC0087\|mgtA\|sp\|P0ABB8\|ATMA_ECOLI | 85.794 | 901 | 125 | 1 | 1 | 901 | 1 | 898 | 0 | 1608 | 100 | BAC0087\|mgtA\|sp\|P0ABB8\|ATMA_ECOLI |
| 17496_chromosome | mntH/yfeP | *Phytobacter ursingii* | Pu-PT2 | JBPPJJ_01628 | BAC0251\|mntH/yfeP\|sp\|P0A769\|MNTH_ECO | 89.563 | 412 | 43 | 0 | 1 | 412 | 1 | 412 | 0 | 728 | 100 | BAC0251\|mntH/yfeP\|sp\|P0A769\|MNTH_ECO |
| 17496_chromosome | mntP/yebN | *Phytobacter ursingii* | Pu-PT2 | JBPPJJ_02198 | BAC0252\|mntP/yebN\|sp\|P76264\|MNTP_EC | 84.409 | 186 | 29 | 0 | 1 | 186 | 1 | 186 | 7,45E-101 | 322 | 99 | BAC0252\|mntP/yebN\|sp\|P76264\|MNTP_ECO |
| 17496_chromosome | mntR | *Phytobacter ursingii* | Pu-PT2 | JBPPJJ_03735 | BAC0253\|mntR\|sp\|P0A9F1\|MNTR_ECOLI | 88.235 | 153 | 17 | 1 | 1 | 152 | 1 | 153 | 2.04e-93 | 263 | 97 | BAC0253\|mntR\|sp\|P0A9F1\|MNTR_ECOLI |
| 17496_chromosome | modA | *Phytobacter ursingii* | Pu-PT2 | JBPPJJ_03793 | BAC0609\|modA\|sp\|P37329\|MODA_ECOLI | 83.922 | 255 | 41 | 0 | 1 | 255 | 1 | 255 | 1,01E-144 | 441 | 99 | BAC0609\|modA\|sp\|P37329\|MODA_ECOLI |
| 17496_chromosome | modB | *Phytobacter ursingii* | Pu-PT2 | JBPPJJ_03792 | BAC0610\|modB\|sp\|P0AF01\|MODB_ECOLI | 92.14 | 229 | 18 | 0 | 1 | 229 | 1 | 229 | 2.25e-140 | 387 | 100 | BAC0610\|modB\|sp\|P0AF01\|MODB_ECOLI |
| 17496_chromosome | modC | *Phytobacter ursingii* | Pu-PT2 | JBPPJJ_03791 | BAC0611\|modC\|sp\|P09833\|MODC_ECOLI | 86.08 | 352 | 49 | 0 | 1 | 352 | 1 | 352 | 0 | 587 | 100 | BAC0611\|modC\|sp\|P09833\|MODC_ECOLI |
| 17496_chromosome | nfsA | *Phytobacter ursingii* | Pu-PT2 | JBPPJJ_03670 | BAC0540\|nfsA\|sp\|P17117\|NFSA_ECOLI | 82.083 | 240 | 43 | 0 | 1 | 240 | 1 | 240 | 1,59E-129 | 402 | 100 | BAC0540\|nfsA\|sp\|P17117\|NFSA_ECOLI |
| 17496_chromosome | nikA | *Phytobacter ursingii* | Pu-PT2 | JBPPJJ_00348 | BAC0270\|nikA\|sp\|P33590\|NIKA_ECOLI | 81.071 | 523 | 99 | 0 | 1 | 523 | 2 | 524 | 0 | 898 | 100 | BAC0270\|nikA\|sp\|P33590\|NIKA_ECOLI |
| 17496_chromosome | nikB | *Phytobacter ursingii* | Pu-PT2 | JBPPJJ_00347 | BAC0271\|nikB\|sp\|P33591\|NIKB_ECOLI | 83.706 | 313 | 51 | 0 | 1 | 313 | 1 | 313 | 0 | 546 | 99 | BAC0271\|nikB\|sp\|P33591\|NIKB_ECOLI |
| 17496_chromosome | nikC | *Phytobacter ursingii* | Pu-PT2 | JBPPJJ_00346 | BAC0272\|nikC\|sp\|P0AFA9\|NIKC_ECOLI | 85.199 | 277 | 41 | 0 | 1 | 277 | 1 | 277 | 9.89e-164 | 451 | 100 | BAC0272\|nikC\|sp\|P0AFA9\|NIKC_ECOLI |
| 17496_chromosome | nikR | *Phytobacter ursingii* | Pu-PT2 | JBPPJJ_00343 | BAC0275\|nikR\|sp\|P0A6Z6\|NIKR_ECOLI | 84.848 | 132 | 20 | 0 | 1 | 132 | 1 | 132 | 3.37e-71 | 206 | 89 | BAC0275\|nikR\|sp\|P0A6Z6\|NIKR_ECOLI |
| 17496_chromosome | oqxA | *Phytobacter ursingii* | Pu-PT2 | JBPPJJ_02354 | BAC0294\|oqxA\|tr\|Q69HW3\|Q69HW3_ECOL | 90.793 | 391 | 36 | 0 | 1 | 391 | 1 | 391 | 0 | 690 | 100 | BAC0294\|oqxA\|tr\|Q69HW3\|Q69HW3_ECOLX |
| 17496_chromosome | oqxB | *Phytobacter ursingii* | Pu-PT2 | JBPPJJ_02353 | BAC0295\|oqxB\|tr\|Q69HW2\|Q69HW2_ECOL | 97.143 | 1050 | 30 | 0 | 1 | 1050 | 1 | 1050 | 0 | 2064 | 100 | BAC0295\|oqxB\|tr\|Q69HW2\|Q69HW2_ECOLX |
| 17496_chromosome | ostA/lptD | *Phytobacter ursingii* | Pu-PT2 | JBPPJJ_04584 | BAC0296\|ostA/lptD\|sp\|P31554\|LPTD_ECOL | 82.015 | 784 | 137 | 3 | 9 | 788 | 1 | 784 | 0 | 1364 | 99 | BAC0296\|ostA/lptD\|sp\|P31554\|LPTD_ECOLI |
| 17496_chromosome | oxyRkp | *Phytobacter ursingii* | Pu-PT2 | JBPPJJ_05292 | BAC0536\|oxyRkp\|tr\|C4WZN6\|C4WZN6_KLE | 97.705 | 305 | 7 | 0 | 1 | 305 | 1 | 305 | 0 | 611 | 100 | BAC0536\|oxyRkp\|tr\|C4WZN6\|C4WZN6_KLEP |
| 17496_chromosome | phoB | *Phytobacter ursingii* | Pu-PT2 | JBPPJJ_03272 | BAC0530\|phoB\|tr\|C4X6T6\|C4X6T6_KLEPN | 90.991 | 222 | 20 | 0 | 1 | 222 | 15 | 236 | 3,26E-136 | 417 | 99 | BAC0530\|phoB\|tr\|C4X6T6\|C4X6T6_KLEPN |
| 17496_chromosome | phoR | *Phytobacter ursingii* | Pu-PT2 | JBPPJJ_03273 | BAC0531\|phoR\|tr\|C4X6T5\|C4X6T5_KLEPN | 80.913 | 482 | 91 | 1 | 1 | 481 | 1 | 482 | 0 | 830 | 99 | BAC0531\|phoR\|tr\|C4X6T5\|C4X6T5_KLEPN |
| 17496_chromosome | pitA | *Phytobacter ursingii* | Pu-PT2 | JBPPJJ_00317 | BAC0312\|pitA\|sp\|P0AFJ7\|PITA_ECOLI | 85.972 | 499 | 69 | 1 | 1 | 498 | 1 | 499 | 0 | 848 | 100 | BAC0312\|pitA\|sp\|P0AFJ7\|PITA_ECOLI |
| 17496_chromosome | pstA | *Phytobacter ursingii* | Pu-PT2 | JBPPJJ_05459 | BAC0315\|pstA\|sp\|P07654\|PSTA_ECOLI | 90.847 | 295 | 27 | 0 | 1 | 295 | 1 | 295 | 0 | 538 | 100 | BAC0315\|pstA\|sp\|P07654\|PSTA_ECOLI |
| 17496_chromosome | pstB | *Phytobacter ursingii* | Pu-PT2 | JBPPJJ_05460 | BAC0316\|pstB\|sp\|P0AAH0\|PSTB_ECOLI | 97.276 | 257 | 7 | 0 | 1 | 257 | 1 | 257 | 0 | 526 | 100 | BAC0316\|pstB\|sp\|P0AAH0\|PSTB_ECOLI |
| 17496_chromosome | pstC | *Phytobacter ursingii* | Pu-PT2 | JBPPJJ_05458 | BAC0317\|pstC\|sp\|P0AGH8\|PSTC_ECOLI | 94.671 | 319 | 17 | 0 | 1 | 319 | 1 | 319 | 0 | 593 | 100 | BAC0317\|pstC\|sp\|P0AGH8\|PSTC_ECOLI |
| 17496_chromosome | pstS | *Phytobacter ursingii* | Pu-PT2 | JBPPJJ_05457 | BAC0318\|pstS\|sp\|P0AG82\|PSTS_ECOLI | 87.861 | 346 | 42 | 0 | 1 | 346 | 1 | 346 | 0 | 602 | 100 | BAC0318\|pstS\|sp\|P0AG82\|PSTS_ECOLI |
| 17496_chromosome | rcnR/yohL | *Phytobacter ursingii* | Pu-PT2 | JBPPJJ_01492 | BAC0332\|rcnR/yohL\|sp\|P64530\|RCNR_ECO | 87.778 | 90 | 11 | 0 | 1 | 90 | 1 | 90 | 2,35E-39 | 161 | 100 | BAC0332\|rcnR/yohL\|sp\|P64530\|RCNR_ECOL |
| 17496_chromosome | robA | *Phytobacter ursingii* | Pu-PT2 | JBPPJJ_04647 | BAC0334\|robA\|sp\|P0ACI0\|ROB_ECOLI | 82.007 | 289 | 52 | 0 | 1 | 289 | 1 | 289 | 0 | 498 | 100 | BAC0334\|robA\|sp\|P0ACI0\|ROB_ECOLI |
| 17496_chromosome | rpoS | *Phytobacter ursingii* | Pu-PT2 | JBPPJJ_01210 | BAC0335\|rpoS\|sp\|P35540\|RPOS_SHIFL | 98.788 | 330 | 4 | 0 | 1 | 330 | 1 | 330 | 0 | 652 | 100 | BAC0335\|rpoS\|sp\|P35540\|RPOS_SHIFL |
| 17496_chromosome | smdA | *Phytobacter ursingii* | Pu-PT2 | JBPPJJ_04209 | BAC0353\|smdA\|tr\|A7VN01\|A7VN01_SERMA | 81.431 | 587 | 109 | 0 | 1 | 587 | 1 | 587 | 0 | 954 | 100 | BAC0353\|smdA\|tr\|A7VN01\|A7VN01_SERMA |
| 17496_chromosome | sodA | *Phytobacter ursingii* | Pu-PT2 | JBPPJJ_05352 | BAC0368\|sodA\|sp\|P00448\|SODM_ECOLI | 96.602 | 206 | 7 | 0 | 1 | 206 | 1 | 206 | 5,55E-137 | 415 | 100 | BAC0368\|sodA\|sp\|P00448\|SODM_ECOLI |
| 17496_chromosome | sodB | *Phytobacter ursingii* | Pu-PT2 | JBPPJJ_03115 | BAC0707\|sodB\|sp\|P0AGD3\|SODF_ECOLI | 90.674 | 193 | 18 | 0 | 1 | 193 | 1 | 193 | 4.61e-133 | 366 | 100 | BAC0707\|sodB\|sp\|P0AGD3\|SODF_ECOLI |
| 17496_chromosome | soxR | *Phytobacter ursingii* | Pu-PT2 | JBPPJJ_05071 | BAC0370\|soxR\|sp\|P0ACS2\|SOXR_ECOLI | 90.132 | 152 | 15 | 0 | 1 | 152 | 1 | 152 | 3.24e-102 | 285 | 100 | BAC0370\|soxR\|sp\|P0ACS2\|SOXR_ECOLI |
| 17496_chromosome | soxS | *Phytobacter ursingii* | Pu-PT2 | JBPPJJ_05072 | BAC0371\|soxS\|sp\|P0A9E2\|SOXS_ECOLI | 90.476 | 105 | 10 | 0 | 1 | 105 | 1 | 105 | 4.9e-69 | 197 | 98 | BAC0371\|soxS\|sp\|P0A9E2\|SOXS_ECOLI |
| 17496_chromosome | sugE | *Phytobacter ursingii* | Pu-PT2 | JBPPJJ_04943 | BAC0378\|sugE\|sp\|P69937\|SUGE_ECOLI | 86.538 | 104 | 14 | 0 | 1 | 104 | 1 | 104 | 1.65e-58 | 171 | 99 | BAC0378\|sugE\|sp\|P69937\|SUGE_ECOLI |
| 17496_chromosome | tolC | *Phytobacter ursingii* | Pu-PT2 | JBPPJJ_00788 | BAC0393\|tolC\|sp\|P02930\|TOLC_ECOLI | 86.777 | 484 | 60 | 2 | 1 | 480 | 1 | 484 | 0 | 823 | 99 | BAC0393\|tolC\|sp\|P02930\|TOLC_ECOLI |
| 17496_chromosome | ychH | *Phytobacter ursingii* | Pu-PT2 | JBPPJJ_02487 | BAC0434\|ychH\|sp\|P0AB49\|YCHH_ECOLI | 86.957 | 92 | 11 | 1 | 1 | 91 | 1 | 92 | 1,89E-30 | 139 | 100 | BAC0434\|ychH\|sp\|P0AB49\|YCHH_ECOLI |
| 17496_chromosome | yieF | *Phytobacter ursingii* | Pu-PT2 | JBPPJJ_05466 | BAC0541\|yieF\|sp\|P0AGE6\|YIEF_ECOLI | 83.422 | 187 | 31 | 0 | 1 | 187 | 1 | 187 | 8,88E-103 | 327 | 99 | BAC0541\|yieF\|sp\|P0AGE6\|YIEF_ECOLI |
| 17496_chromosome | zntR/yhdM | *Phytobacter ursingii* | Pu-PT2 | JBPPJJ_00524 | BAC0462\|zntR/yhdM\|sp\|P0ACS5\|ZNTR_EC | 86.429 | 140 | 19 | 0 | 1 | 140 | 1 | 140 | 8.27e-91 | 255 | 99 | BAC0462\|zntR/yhdM\|sp\|P0ACS5\|ZNTR_ECO |
| 17496_chromosome | znuB/yebI | *Phytobacter ursingii* | Pu-PT2 | JBPPJJ_02156 | BAC0464\|znuB/yebI\|sp\|P39832\|ZNUB_ECO | 92.337 | 261 | 20 | 0 | 1 | 261 | 1 | 261 | 7,69E-158 | 475 | 100 | BAC0464\|znuB/yebI\|sp\|P39832\|ZNUB_ECOL |

| | | | | | | | | | | | | | | | | | | |
|---|---|---|---|---|---|---|---|---|---|---|---|---|---|---|---|---|---|---|
| 17496_chromosome | znuC/yebM | *Phytobacter ursingii* | Pu-PT2 | | JBPPJJ_02157 | BAC0465\|znuC/yebM\|sp\|P0A9X1\|ZNUC_EC | 88 | 250 | 30 | 0 | 1 | 250 | 1 | 250 | 6,78E-149 | 449 | 99 | BAC0465\|znuC/yebM\|sp\|P0A9X1\|ZNUC_ECC |
| 17496_chromosome | zraR/hydH | *Phytobacter ursingii* | Pu-PT2 | | JBPPJJ_05143 | BAC0467\|zraR/hydH\|sp\|P14375\|ZRAR_ECC | 81.982 | 444 | 76 | 2 | 1 | 443 | 1 | 441 | 0 | 733 | 100 | BAC0467\|zraR/hydH\|sp\|P14375\|ZRAR_ECOL |
| 17496_chromosome | zupT/ygiE | *Phytobacter ursingii* | Pu-PT2 | | JBPPJJ_00784 | BAC0469\|zupT/ygiE\|sp\|P0A8H3\|ZUPT_ECO | 88.803 | 259 | 27 | 1 | 1 | 259 | 1 | 257 | 9,10E-142 | 431 | 100 | BAC0469\|zupT/ygiE\|sp\|P0A8H3\|ZUPT_ECOL |
| 17496_chromosome | zur/yjbK | *Phytobacter ursingii* | Pu-PT2 | | JBPPJJ_05089 | BAC0470\|zur/yjbK\|sp\|P0AC51\|ZUR_ECOLI | 88.304 | 171 | 20 | 0 | 1 | 171 | 1 | 171 | 1.9e-114 | 317 | 100 | BAC0470\|zur/yjbK\|sp\|P0AC51\|ZUR_ECOLI |
| 17496_plasmid_AA831 | arsA | *Phytobacter ursingii* | Pu-PT2 | 4 | OCGMAH_0008 | BAC0030\|arsA\|sp\|P52145\|ARSA2_ECOLX | 98.971 | 583 | 6 | 0 | 1 | 583 | 1 | 583 | 0 | 1177 | 100 | BAC0030\|arsA\|sp\|P52145\|ARSA2_ECOLX |
| 17496_plasmid_AA831 | arsB | *Phytobacter ursingii* | Pu-PT2 | 4 | OCGMAH_0009 | BAC0576\|arsB\|sp\|P52146\|ARSB2_ECOLX | 99.534 | 429 | 2 | 0 | 1 | 429 | 1 | 429 | 0 | 822 | 100 | BAC0576\|arsB\|sp\|P52146\|ARSB2_ECOLX |
| 17496_plasmid_AA831 | arsC | *Phytobacter ursingii* | Pu-PT2 | 4 | OCGMAH_0010 | BAC0583\|arsC\|sp\|P52147\|ARSC2_ECOLX | 99.291 | 141 | 1 | 0 | 1 | 141 | 1 | 141 | 1.43e-102 | 285 | 100 | BAC0583\|arsC\|sp\|P52147\|ARSC2_ECOLX |
| 17496_plasmid_AA831 | arsD | *Phytobacter ursingii* | Pu-PT2 | 4 | OCGMAH_0007 | BAC0587\|arsD\|sp\|P52148\|ARSD2_ECOLX | 98.333 | 120 | 2 | 0 | 1 | 120 | 1 | 120 | 1,76E-71 | 245 | 100 | BAC0587\|arsD\|sp\|P52148\|ARSD2_ECOLX |
| 17496_plasmid_AA831 | arsR | *Phytobacter ursingii* | Pu-PT2 | 4 | OCGMAH_0006 | BAC0591\|arsR\|sp\|P52144\|ARSR2_ECOLX | 100 | 117 | 0 | 0 | 1 | 117 | 1 | 117 | 2.09e-84 | 237 | 100 | BAC0591\|arsR\|sp\|P52144\|ARSR2_ECOLX |
| 17496_plasmid_AA831 | chrA | *Phytobacter ursingii* | Pu-PT2 | 4 | OCGMAH_0123 | tr\|A0ABN6LZT4\|A0ABN6LZT4_9ENTR | 100 | 459 | 0 | 0 | 1 | 459 | 1 | 459 | 0 | 901 | 100 | tr\|A0ABN6LZT4\|A0ABN6LZT4_9ENTR |
| 17496_plasmid_AA831 | chrB | *Phytobacter ursingii* | Pu-PT2 | 4 | OCGMAH_0122 | tr\|A0ABN6LZX9\|A0ABN6LZX9_9ENTR | 100 | 325 | 0 | 0 | 1 | 325 | 1 | 325 | 0 | 665 | 100 | tr\|A0ABN6LZX9\|A0ABN6LZX9_9ENTR |
| 17496_plasmid_AA831 | merA | *Phytobacter ursingii* | Pu-PT2 | 4 | OCGMAH_0019 | sp\|Q51772\|MERA_PSEFL | 99.635 | 548 | 2 | 0 | 1 | 548 | 1 | 548 | 0 | 1105 | 100 | sp\|Q51772\|MERA_PSEFL |
| 17496_plasmid_AA831 | merD | *Phytobacter ursingii* | Pu-PT2 | 4 | OCGMAH_0018 | BAC0666\|merD\|tr\|O66018\|O66018_PSEST | 98.347 | 121 | 2 | 0 | 1 | 121 | 1 | 121 | 8.27e-83 | 233 | 100 | BAC0666\|merD\|tr\|O66018\|O66018_PSEST |
| 17496_plasmid_AA831 | merE | *Phytobacter ursingii* | Pu-PT2 | 4 | OCGMAH_0017 | BAC0672\|merE\|tr\|Q79BE4\|Q79BE4_PSEST | 100 | 78 | 0 | 0 | 1 | 78 | 1 | 78 | 3,10E-38 | 157 | 100 | BAC0672\|merE\|tr\|Q79BE4\|Q79BE4_PSEST |
| 17496_plasmid_AA831 | merF | *Phytobacter ursingii* | Pu-PT2 | 4 | OCGMAH_0020 | BAC0228\|merF\|tr\|Q2QCN0\|Q2QCN0_9PSED | 100 | 81 | 0 | 0 | 1 | 81 | 1 | 81 | 8,24E-40 | 159 | 100 | BAC0228\|merF\|tr\|Q2QCN0\|Q2QCN0_9PSED |
| 17496_plasmid_AA831 | merP | *Phytobacter ursingii* | Pu-PT2 | 4 | OCGMAH_0021 | sp\|Q51770\|MERP_PSEFL | 100 | 91 | 0 | 0 | 1 | 91 | 1 | 91 | 4.01e-62 | 179 | 100 | sp\|Q51770\|MERP_PSEFL |
| 17496_plasmid_AA831 | merR2 | *Phytobacter ursingii* | Pu-PT2 | 4 | OCGMAH_0023 | BAC0688\|merR2\|tr\|Q79B70\|Q79B70_PSEST | 94.444 | 144 | 8 | 0 | 1 | 144 | 1 | 144 | 1,18E-85 | 283 | 100 | BAC0688\|merR2\|tr\|Q79B70\|Q79B70_PSEST |
| 17496_plasmid_AA831 | merT | *Phytobacter ursingii* | Pu-PT2 | 4 | OCGMAH_0022 | sp\|Q51769\|MERT_PSEFL | 99.138 | 116 | 1 | 0 | 1 | 116 | 1 | 116 | 4,95E-63 | 223 | 100 | sp\|Q51769\|MERT_PSEFL |
| 17496_plasmid_AA831 | ncrA | *Phytobacter ursingii* | Pu-PT2 | 4 | OCGMAH_0118 | BAC0263\|ncrA\|tr\|Q06VT3\|Q06VT3_9BACT | 100 | 432 | 0 | 0 | 1 | 432 | 1 | 432 | 0 | 865 | 100 | BAC0263\|ncrA\|tr\|Q06VT3\|Q06VT3_9BACT |
| 17496_plasmid_AA831 | ncrB | *Phytobacter ursingii* | Pu-PT2 | 4 | OCGMAH_0117 | BAC0264\|ncrB\|tr\|Q06VT2\|Q06VT2_9BACT | 100 | 89 | 0 | 0 | 1 | 89 | 1 | 89 | 1.15e-61 | 177 | 100 | BAC0264\|ncrB\|tr\|Q06VT2\|Q06VT2_9BACT |
| 17496_plasmid_AA831 | ncrC | *Phytobacter ursingii* | Pu-PT2 | 4 | OCGMAH_0116 | BAC0265\|ncrC\|tr\|D5CKG5\|D5CKG5_ENTCC | 100 | 376 | 0 | 0 | 1 | 376 | 1 | 376 | 0 | 768 | 100 | BAC0265\|ncrC\|tr\|D5CKG5\|D5CKG5_ENTCC |
| 17496_plasmid_AA831 | ncrY | *Phytobacter ursingii* | Pu-PT2 | 4 | OCGMAH_0115 | BAC0266\|ncrY\|tr\|Q06VT0\|Q06VT0_9BACT | 100 | 136 | 0 | 0 | 1 | 136 | 5 | 140 | 1,67E-85 | 282 | 100 | BAC0266\|ncrY\|tr\|Q06VT0\|Q06VT0_9BACT |
| 17496_plasmid_AA831 | pcoA | *Phytobacter ursingii* | Pu-PT2 | 4 | OCGMAH_0064 | BAC0303\|pcoA\|sp\|Q47452\|PCOA_ECOLX | 100 | 605 | 0 | 0 | 1 | 605 | 1 | 605 | 0 | 1255 | 100 | BAC0303\|pcoA\|sp\|Q47452\|PCOA_ECOLX |
| 17496_plasmid_AA831 | pcoB | *Phytobacter ursingii* | Pu-PT2 | 4 | OCGMAH_0063 | BAC0304\|pcoB\|sp\|Q47453\|PCOB_ECOLX | 99.662 | 296 | 1 | 0 | 3 | 298 | 1 | 296 | 0 | 608 | 99 | BAC0304\|pcoB\|sp\|Q47453\|PCOB_ECOLX |
| 17496_plasmid_AA831 | pcoC | *Phytobacter ursingii* | Pu-PT2 | 4 | OCGMAH_0062 | BAC0305\|pcoC\|sp\|Q47454\|PCOC_ECOLX | 100 | 126 | 0 | 0 | 1 | 126 | 1 | 126 | 1,04E-75 | 256 | 100 | BAC0305\|pcoC\|sp\|Q47454\|PCOC_ECOLX |
| 17496_plasmid_AA831 | pcoD | *Phytobacter ursingii* | Pu-PT2 | 4 | OCGMAH_0061 | BAC0306\|pcoD\|sp\|Q47455\|PCOD_ECOLX | 100 | 309 | 0 | 0 | 1 | 309 | 1 | 309 | 0 | 612 | 100 | BAC0306\|pcoD\|sp\|Q47455\|PCOD_ECOLX |
| 17496_plasmid_AA831 | pcoE | *Phytobacter ursingii* | Pu-PT2 | 4 | OCGMAH_0058 | BAC0307\|pcoE\|sp\|Q47459\|PCOE_ECOLX | 90.972 | 144 | 13 | 0 | 1 | 144 | 1 | 144 | 1.94e-83 | 237 | 100 | BAC0307\|pcoE\|sp\|Q47459\|PCOE_ECOLX |
| 17496_plasmid_AA831 | pcoR | *Phytobacter ursingii* | Pu-PT2 | 4 | OCGMAH_0060 | BAC0308\|pcoR\|sp\|Q47456\|PCOR_ECOLX | 100 | 226 | 0 | 0 | 1 | 226 | 1 | 226 | 6,75E-153 | 457 | 100 | BAC0308\|pcoR\|sp\|Q47456\|PCOR_ECOLX |
| 17496_plasmid_AA831 | pcoS | *Phytobacter ursingii* | Pu-PT2 | 4 | OCGMAH_0059 | BAC0309\|pcoS\|sp\|Q47457\|PCOS_ECOLX | 98.712 | 466 | 6 | 0 | 1 | 466 | 1 | 466 | 0 | 945 | 100 | BAC0309\|pcoS\|sp\|Q47457\|PCOS_ECOLX |
| 17496_plasmid_AA831 | silA | *Phytobacter ursingii* | Pu-PT2 | 4 | OCGMAH_0071 | BAC0341\|silA\|sp\|Q9ZHC9\|SILA_SALTM | 99.141 | 1048 | 9 | 0 | 1 | 1048 | 1 | 1048 | 0 | 2103 | 100 | BAC0341\|silA\|sp\|Q9ZHC9\|SILA_SALTM |
| 17496_plasmid_AA831 | silB | *Phytobacter ursingii* | Pu-PT2 | 4 | OCGMAH_0072 | BAC0342\|silB\|sp\|Q9ZHD0\|SILB_SALTM | 96.047 | 430 | 17 | 0 | 1 | 430 | 1 | 430 | 0 | 857 | 100 | BAC0342\|silB\|sp\|Q9ZHD0\|SILB_SALTM |
| 17496_plasmid_AA831 | silC | *Phytobacter ursingii* | Pu-PT2 | 4 | OCGMAH_0074 | BAC0343\|silC\|sp\|Q9ZHD2\|SILC_SALTM | 96.529 | 461 | 16 | 0 | 102 | 562 | 1 | 461 | 0 | 906 | 82 | BAC0343\|silC\|sp\|Q9ZHD2\|SILC_SALTM |
| 17496_plasmid_AA831 | silE | *Phytobacter ursingii* | Pu-PT2 | 4 | OCGMAH_0077 | BAC0344\|silE\|sp\|Q9Z4N3\|SILE_SALTM | 85.315 | 143 | 21 | 0 | 1 | 143 | 1 | 143 | 1,68E-72 | 249 | 100 | BAC0344\|silE\|sp\|Q9Z4N3\|SILE_SALTM |
| 17496_plasmid_AA831 | silF | *Phytobacter ursingii* | Pu-PT2 | 4 | OCGMAH_0073 | tr\|R4WBT7\|R4WBT7_KLEPN | 97.436 | 117 | 3 | 0 | 1 | 117 | 1 | 117 | 1.37e-82 | 232 | 100 | tr\|R4WBT7\|R4WBT7_KLEPN |
| 17496_plasmid_AA831 | silP | *Phytobacter ursingii* | Pu-PT2 | 4 | OCGMAH_0069 | BAC0346\|silP\|sp\|Q9ZHC7\|SILP_SALTM | 97.052 | 814 | 23 | 1 | 1 | 813 | 11 | 824 | 0 | 1610 | 100 | BAC0346\|silP\|sp\|Q9ZHC7\|SILP_SALTM |
| 17496_plasmid_AA831 | silR | *Phytobacter ursingii* | Pu-PT2 | 4 | OCGMAH_0075 | BAC0347\|silR\|sp\|Q9ZHD3\|SILR_SALTM | 92.021 | 188 | 13 | 2 | 1 | 186 | 41 | 228 | 3,79E-106 | 340 | 100 | BAC0347\|silR\|sp\|Q9ZHD3\|SILR_SALTM |
| 17496_plasmid_AA831 | silS | *Phytobacter ursingii* | Pu-PT2 | 4 | OCGMAH_0076 | BAC0348\|silS\|sp\|Q9ZHD4\|SILS_SALTM | 92.915 | 494 | 31 | 3 | 1 | 490 | 1 | 494 | 0 | 923 | 99 | BAC0348\|silS\|sp\|Q9ZHD4\|SILS_SALTM |
| 17614_chromosome | acrA | *Phytobacter diazotrophicus* | Pd-PT2 | | BNPBKH_02412 | BAC0005\|acrA\|sp\|P0AE06\|ACRA_ECOLI | 84.171 | 398 | 62 | 1 | 1 | 398 | 1 | 397 | 0 | 642 | 100 | BAC0005\|acrA\|sp\|P0AE06\|ACRA_ECOLI |
| 17614_chromosome | acrB | *Phytobacter diazotrophicus* | Pd-PT2 | | BNPBKH_02413 | BAC0006\|acrB\|sp\|P31224\|ACRB_ECOLI | 89.323 | 1049 | 112 | 0 | 1 | 1049 | 1 | 1049 | 0 | 1909 | 100 | BAC0006\|acrB\|sp\|P31224\|ACRB_ECOLI |
| 17614_chromosome | acrD | *Phytobacter diazotrophicus* | Pd-PT2 | | BNPBKH_04277 | BAC0563\|acrD\|tr\|Q8ZN77\|Q8ZN77_SALTY | 90.821 | 1035 | 95 | 0 | 1 | 1035 | 1 | 1035 | 0 | 1950 | 99 | BAC0563\|acrD\|tr\|Q8ZN77\|Q8ZN77_SALTY |
| 17614_chromosome | actP/yjcG | *Phytobacter diazotrophicus* | Pd-PT2 | | BNPBKH_00923 | BAC0564\|actP/yjcG\|sp\|P32705\|ACTP_ECOL | 90.893 | 549 | 50 | 0 | 1 | 549 | 1 | 549 | 0 | 1010 | 100 | BAC0564\|actP/yjcG\|sp\|P32705\|ACTP_ECOLI |
| 17614_chromosome | arsB | *Phytobacter diazotrophicus* | Pd-PT2 | | BNPBKH_05469 | BAC0577\|arsB\|sp\|P74985\|ARSB_YEREN | 90.676 | 429 | 40 | 0 | 1 | 429 | 1 | 429 | 0 | 767 | 100 | BAC0577\|arsB\|sp\|P74985\|ARSB_YEREN |
| 17614_chromosome | arsC | *Phytobacter diazotrophicus* | Pd-PT2 | | BNPBKH_00427 | BAC0584\|arsC\|sp\|O50595\|ARSC_ACIMA | 92.199 | 141 | 11 | 0 | 1 | 141 | 1 | 141 | 1,37E-79 | 267 | 100 | BAC0584\|arsC\|sp\|O50595\|ARSC_ACIMA |
| 17614_chromosome | arsC | *Phytobacter diazotrophicus* | Pd-PT2 | | BNPBKH_05470 | BAC0584\|arsC\|sp\|O50595\|ARSC_ACIMA | 83.688 | 141 | 23 | 0 | 1 | 141 | 1 | 141 | 8.91e-92 | 258 | 100 | BAC0584\|arsC\|sp\|O50595\|ARSC_ACIMA |
| 17614_chromosome | arsH | *Phytobacter diazotrophicus* | Pd-PT2 | | BNPBKH_05467 | BAC0034\|arsH\|tr\|E8PS81\|E8PS81_YERPE | 91.81 | 232 | 19 | 0 | 1 | 232 | 1 | 232 | 2.06e-164 | 449 | 100 | BAC0034\|arsH\|tr\|E8PS81\|E8PS81_YERPE |
| 17614_chromosome | arsR | *Phytobacter diazotrophicus* | Pd-PT2 | | BNPBKH_05468 | BAC0588\|arsR\|tr\|P74986\|P74986_YEREN | 82.178 | 101 | 17 | 1 | 1 | 100 | 1 | 101 | 6.64e-59 | 172 | 94 | BAC0588\|arsR\|tr\|P74986\|P74986_YEREN |
| 17614_chromosome | baeR | *Phytobacter diazotrophicus* | Pd-PT2 | | BNPBKH_01841 | BAC0039\|baeR\|sp\|P69228\|BAER_ECOLI | 93.333 | 240 | 16 | 0 | 1 | 240 | 1 | 240 | 2,21E-152 | 459 | 100 | BAC0039\|baeR\|sp\|P69228\|BAER_ECOLI |
| 17614_chromosome | bcr | *Phytobacter diazotrophicus* | Pd-PT2 | | BNPBKH_03662 | BAC0041\|bcr\|sp\|P28246\|BCR_ECOLI | 85.859 | 396 | 56 | 0 | 1 | 396 | 1 | 396 | 0 | 661 | 99 | BAC0041\|bcr\|sp\|P28246\|BCR_ECOLI |
| 17614_chromosome | bhsA/ycfR/com | *Phytobacter diazotrophicus* | Pd-PT2 | | BNPBKH_01301 | BAC0049\|bhsA/ycfR/comC\|sp\|P0AB40\|BHSA | 80 | 85 | 17 | 0 | 1 | 85 | 1 | 85 | 3,83E-31 | 140 | 100 | BAC0049\|bhsA/ycfR/comC\|sp\|P0AB40\|BHSA_ |
| 17614_chromosome | chrA | *Phytobacter diazotrophicus* | Pd-PT2 | | BNPBKH_02583 | tr\|A0ABN6LZT4\|A0ABN6LZT4_9ENTR | 100 | 459 | 0 | 0 | 1 | 459 | 1 | 459 | 0 | 901 | 100 | tr\|A0ABN6LZT4\|A0ABN6LZT4_9ENTR |
| 17614_chromosome | chrB | *Phytobacter diazotrophicus* | Pd-PT2 | | BNPBKH_02584 | tr\|A0ABN6LZX9\|A0ABN6LZX9_9ENTR | 100 | 325 | 0 | 0 | 1 | 325 | 1 | 325 | 0 | 665 | 100 | tr\|A0ABN6LZX9\|A0ABN6LZX9_9ENTR |
| 17614_chromosome | copA | *Phytobacter diazotrophicus* | Pd-PT2 | | BNPBKH_02391 | BAC0725\|copA\|sp\|Q59385\|COPA_ECOLI | 84.772 | 834 | 126 | 1 | 1 | 833 | 1 | 834 | 0 | 1390 | 100 | BAC0725\|copA\|sp\|Q59385\|COPA_ECOLI |
| 17614_chromosome | corA | *Phytobacter diazotrophicus* | Pd-PT2 | | BNPBKH_00622 | BAC0641\|corA\|sp\|P0A2R8\|CORA_SALTY | 95.253 | 316 | 15 | 0 | 1 | 316 | 1 | 316 | 0 | 616 | 100 | BAC0641\|corA\|sp\|P0A2R8\|CORA_SALTY |
| 17614_chromosome | corC | *Phytobacter diazotrophicus* | Pd-PT2 | | BNPBKH_03177 | BAC0088\|corC\|sp\|P0A2L3\|CORC_SALTY | 93.493 | 292 | 18 | 1 | 1 | 291 | 1 | 292 | 0 | 526 | 100 | BAC0088\|corC\|sp\|P0A2L3\|CORC_SALTY |
| 17614_chromosome | corD | *Phytobacter diazotrophicus* | Pd-PT2 | | BNPBKH_05162 | BAC0644\|corD\|sp\|Q56017\|APAG_SALTY | 85.6 | 125 | 18 | 0 | 1 | 125 | 1 | 125 | 1,25E-61 | 221 | 100 | BAC0644\|corD\|sp\|Q56017\|APAG_SALTY |
| 17614_chromosome | cpxA | *Phytobacter diazotrophicus* | Pd-PT2 | | BNPBKH_04606 | BAC0532\|cpxA\|tr\|C4WZK5\|C4WZK5_KLEPN | 94.53 | 457 | 25 | 0 | 1 | 457 | 1 | 457 | 0 | 822 | 100 | BAC0532\|cpxA\|tr\|C4WZK5\|C4WZK5_KLEPN |
| 17614_chromosome | cpxR | *Phytobacter diazotrophicus* | Pd-PT2 | | BNPBKH_04605 | BAC0533\|cpxR\|tr\|C4WZK6\|C4WZK6_KLEPN | 96.121 | 232 | 9 | 0 | 1 | 232 | 1 | 232 | 4.62e-155 | 425 | 100 | BAC0533\|cpxR\|tr\|C4WZK6\|C4WZK6_KLEPN |
| 17614_chromosome | cueR/ybbI | *Phytobacter diazotrophicus* | Pd-PT2 | | BNPBKH_02390 | BAC0105\|cueR/ybbI\|sp\|P0A9G4\|CUER_ECC | 84.328 | 134 | 21 | 0 | 1 | 134 | 1 | 134 | 2.51e-86 | 243 | 97 | BAC0105\|cueR/ybbI\|sp\|P0A9G4\|CUER_ECOI |
| 17614_chromosome | cutA | *Phytobacter diazotrophicus* | Pd-PT2 | | BNPBKH_01683 | BAC0113\|cutA\|sp\|P69488\|CUTA_ECOLI | 80.392 | 102 | 20 | 0 | 6 | 107 | 11 | 112 | 8.94e-61 | 177 | 95 | BAC0113\|cutA\|sp\|P69488\|CUTA_ECOLI |
| 17614_chromosome | cutE/lnt | *Phytobacter diazotrophicus* | Pd-PT2 | | BNPBKH_03178 | BAC0115\|cutE/lnt\|sp\|P23930\|LNT_ECOLI | 83.203 | 512 | 86 | 0 | 1 | 512 | 1 | 512 | 0 | 880 | 100 | BAC0115\|cutE/lnt\|sp\|P23930\|LNT_ECOLI |
| 17614_chromosome | dsbA | *Phytobacter diazotrophicus* | Pd-PT2 | | BNPBKH_00311 | BAC0136\|dsbA\|sp\|P0AEG4\|DSBA_ECOLI | 80.769 | 208 | 39 | 1 | 1 | 207 | 1 | 208 | 3,51E-114 | 360 | 100 | BAC0136\|dsbA\|sp\|P0AEG4\|DSBA_ECOLI |
| 17614_chromosome | dsbB | *Phytobacter diazotrophicus* | Pd-PT2 | | BNPBKH_02752 | BAC0137\|dsbB\|sp\|P0A6M2\|DSBB_ECOLI | 82.955 | 176 | 30 | 0 | 1 | 176 | 1 | 176 | 1.18e-112 | 313 | 100 | BAC0137\|dsbB\|sp\|P0A6M2\|DSBB_ECOLI |
| 17614_chromosome | dsbC | *Phytobacter diazotrophicus* | Pd-PT2 | | BNPBKH_01497 | BAC0138\|dsbC\|sp\|P0AEG6\|DSBC_ECOLI | 82.278 | 237 | 41 | 1 | 1 | 237 | 1 | 236 | 1.87e-149 | 411 | 100 | BAC0138\|dsbC\|sp\|P0AEG6\|DSBC_ECOLI |
| 17614_chromosome | emmdR | *Phytobacter diazotrophicus* | Pd-PT2 | | BNPBKH_05436 | BAC0146\|emmdR\|tr\|D5CJ69\|D5CJ69_ENTC | 89.542 | 459 | 48 | 0 | 1 | 459 | 1 | 459 | 0 | 825 | 99 | BAC0146\|emmdR\|tr\|D5CJ69\|D5CJ69_ENTCC |
| 17614_chromosome | emrA | *Phytobacter diazotrophicus* | Pd-PT2 | | BNPBKH_01387 | BAC0147\|emrA\|sp\|P27303\|EMRA_ECOLI | 83.077 | 390 | 66 | 0 | 1 | 390 | 1 | 390 | 0 | 659 | 100 | BAC0147\|emrA\|sp\|P27303\|EMRA_ECOLI |
| 17614_chromosome | emrB | *Phytobacter diazotrophicus* | Pd-PT2 | | BNPBKH_01386 | BAC0148\|emrB\|sp\|P0AEJ0\|EMRB_ECOLI | 94.024 | 502 | 30 | 0 | 1 | 502 | 1 | 502 | 0 | 939 | 98 | BAC0148\|emrB\|sp\|P0AEJ0\|EMRB_ECOLI |
| 17614_chromosome | emrD | *Phytobacter diazotrophicus* | Pd-PT2 | | BNPBKH_04749 | BAC0149\|emrD\|sp\|P31442\|EMRD_ECOLI | 82.564 | 390 | 68 | 0 | 1 | 390 | 1 | 390 | 0 | 567 | 94 | BAC0149\|emrD\|sp\|P31442\|EMRD_ECOLI |
| 17614_chromosome | emrR | *Phytobacter diazotrophicus* | Pd-PT2 | | BNPBKH_01388 | BAC0559\|emrR\|sp\|P0ACR9\|MPRA_ECOLI | 91.429 | 175 | 15 | 0 | 1 | 175 | 1 | 175 | 1,52E-105 | 335 | 99 | BAC0559\|emrR\|sp\|P0ACR9\|MPRA_ECOLI |
| 17614_chromosome | fabI | *Phytobacter diazotrophicus* | Pd-PT2 | | BNPBKH_00737 | BAC0156\|fabI\|sp\|P0AEK4\|FABI_ECOLI | 93.893 | 262 | 16 | 0 | 1 | 262 | 1 | 262 | 0 | 510 | 100 | BAC0156\|fabI\|sp\|P0AEK4\|FABI_ECOLI |
| 17614_chromosome | fieF/yiip | *Phytobacter diazotrophicus* | Pd-PT2 | | BNPBKH_04603 | BAC0167\|fieF/yiip\|sp\|P69380\|FIEF_ECOLI | 88.356 | 292 | 34 | 0 | 1 | 292 | 1 | 292 | 0 | 516 | 99 | BAC0167\|fieF/yiip\|sp\|P69380\|FIEF_ECOLI |
| 17614_chromosome | glpF | *Phytobacter diazotrophicus* | Pd-PT2 | | BNPBKH_04590 | BAC0181\|glpF\|sp\|P0AER0\|GLPF_ECOLI | 89.362 | 282 | 29 | 1 | 1 | 282 | 1 | 281 | 0 | 515 | 100 | BAC0181\|glpF\|sp\|P0AER0\|GLPF_ECOLI |
| 17614_chromosome | ibpA | *Phytobacter diazotrophicus* | Pd-PT2 | | BNPBKH_04739 | BAC0194\|ibpA\|sp\|P0C054\|IBPA_ECOLI | 94.161 | 137 | 8 | 0 | 1 | 137 | 1 | 137 | 9,34E-80 | 265 | 100 | BAC0194\|ibpA\|sp\|P0C054\|IBPA_ECOLI |
| 17614_chromosome | ibpB | *Phytobacter diazotrophicus* | Pd-PT2 | | BNPBKH_04740 | BAC0195\|ibpB\|sp\|P0C058\|IBPB_ECOLI | 80.986 | 142 | 27 | 0 | 1 | 142 | 1 | 142 | 2,54E-70 | 244 | 100 | BAC0195\|ibpB\|sp\|P0C058\|IBPB_ECOLI |
| 17614_chromosome | iclR | *Phytobacter diazotrophicus* | Pd-PT2 | | BNPBKH_01699 | BAC0196\|iclR\|sp\|P16528\|ICLR_ECOLI | 87.591 | 274 | 34 | 0 | 1 | 274 | 1 | 274 | 0 | 497 | 99 | BAC0196\|iclR\|sp\|P16528\|ICLR_ECOLI |
| 17614_chromosome | kexD | *Phytobacter diazotrophicus* | Pd-PT2 | | BNPBKH_03515 | BAC0492\|kexD\|tr\|A6TA71\|A6TA71_KLEP7 | 86.017 | 1037 | 145 | 0 | 1 | 1037 | 1 | 1037 | 0 | 1835 | 99 | BAC0492\|kexD\|tr\|A6TA71\|A6TA71_KLEP7 |
| 17614_chromosome | kpnE | *Phytobacter diazotrophicus* | Pd-PT2 | | BNPBKH_00447 | BAC0476\|kpnE\|tr\|C4X7Z3\|C4X7Z3_KLEPN | 81.667 | 120 | 22 | 0 | 1 | 120 | 1 | 120 | 1.63e-65 | 189 | 100 | BAC0476\|kpnE\|tr\|C4X7Z3\|C4X7Z3_KLEPN |
| 17614_chromosome | kpnF | *Phytobacter diazotrophicus* | Pd-PT2 | | BNPBKH_00448 | BAC0477\|kpnF\|tr\|C4X7Z4\|C4X7Z4_KLEPN | 83.486 | 109 | 18 | 0 | 1 | 109 | 1 | 109 | 6.4e-63 | 182 | 100 | BAC0477\|kpnF\|tr\|C4X7Z4\|C4X7Z4_KLEPN |
| 17614_chromosome | kpnO | *Phytobacter diazotrophicus* | Pd-PT2 | | BNPBKH_03680 | BAC0529\|kpnO\|tr\|C4XBC3\|C4XBC3_KLEPN | 82.667 | 375 | 53 | 3 | 1 | 373 | 1 | 365 | 0 | 607 | 100 | BAC0529\|kpnO\|tr\|C4XBC3\|C4XBC3_KLEPN |
| 17614_chromosome | marA | *Phytobacter diazotrophicus* | Pd-PT2 | | BNPBKH_00830 | BAC0560\|marA\|sp\|P0ACH5\|MARA_ECOLI | 92.126 | 127 | 10 | 0 | 1 | 127 | 1 | 127 | 2,63E-71 | 245 | 100 | BAC0560\|marA\|sp\|P0ACH5\|MARA_ECOLI |
| 17614_chromosome | marR | *Phytobacter diazotrophicus* | Pd-PT2 | | BNPBKH_00829 | BAC0561\|marR\|sp\|P27245\|MARR_ECOLI | 87.5 | 144 | 18 | 0 | 11 | 154 | 1 | 144 | 5,68E-79 | 266 | 94 | BAC0561\|marR\|sp\|P27245\|MARR_ECOLI |
| 17614_chromosome | mdfA/cmr | *Phytobacter diazotrophicus* | Pd-PT2 | | BNPBKH_03863 | BAC0208\|mdfA/cmr\|sp\|P0AEY8\|MDFA_ECO | 87.286 | 409 | 52 | 0 | 1 | 409 | 1 | 409 | 0 | 716 | 99 | BAC0208\|mdfA/cmr\|sp\|P0AEY8\|MDFA_ECOL |
| 17614_chromosome | mdtB/yegN | *Phytobacter diazotrophicus* | Pd-PT2 | | BNPBKH_01837 | BAC0211\|mdtB/yegN\|sp\|P76398\|MDTB_ECC | 90.288 | 1040 | 101 | 0 | 1 | 1040 | 1 | 1040 | 0 | 1839 | 100 | BAC0211\|mdtB/yegN\|sp\|P76398\|MDTB_ECOI |
| 17614_chromosome | mdtC/yegO | *Phytobacter diazotrophicus* | Pd-PT2 | | BNPBKH_01838 | BAC0212\|mdtC/yegO\|sp\|P76399\|MDTC_EC | 89.756 | 1025 | 105 | 0 | 1 | 1025 | 1 | 1025 | 0 | 1823 | 100 | BAC0212\|mdtC/yegO\|sp\|P76399\|MDTC_ECO |
| 17614_chromosome | mdtG/yceE | *Phytobacter diazotrophicus* | Pd-PT2 | | BNPBKH_01362 | BAC0215\|mdtG/yceE\|sp\|P25744\|MDTG_EC | 83.168 | 404 | 68 | 0 | 2 | 405 | 5 | 408 | 0 | 660 | 99 | BAC0215\|mdtG/yceE\|sp\|P25744\|MDTG_ECO |
| 17614_chromosome | mdtK/ydhE | *Phytobacter diazotrophicus* | Pd-PT2 | | BNPBKH_03415 | BAC0218\|mdtK/ydhE\|sp\|P37340\|MDTK_ECC | 89.059 | 457 | 50 | 0 | 1 | 457 | 1 | 457 | 0 | 813 | 100 | BAC0218\|mdtK/ydhE\|sp\|P37340\|MDTK_ECOI |
| 17614_chromosome | mgtA | *Phytobacter diazotrophicus* | Pd-PT2 | | BNPBKH_02296 | BAC0087\|mgtA\|sp\|P0ABB8\|ATMA_ECOLI | 85.128 | 901 | 131 | 1 | 1 | 901 | 1 | 898 | 0 | 1600 | 100 | BAC0087\|mgtA\|sp\|P0ABB8\|ATMA_ECOLI |
| 17614_chromosome | mntH/yfeP | *Phytobacter diazotrophicus* | Pd-PT2 | | BNPBKH_02122 | BAC0251\|mntH/yfeP\|sp\|P0A769\|MNTH_ECC | 90.291 | 412 | 40 | 0 | 1 | 412 | 1 | 412 | 0 | 731 | 100 | BAC0251\|mntH/yfeP\|sp\|P0A769\|MNTH_ECOI |
| 17614_chromosome | mntP/yebN | *Phytobacter diazotrophicus* | Pd-PT2 | | BNPBKH_03821 | BAC0252\|mntP/yebN\|sp\|P76264\|MNTP_ECC | 82.258 | 186 | 33 | 0 | 1 | 186 | 1 | 186 | 8.51e-113 | 315 | 99 | BAC0252\|mntP/yebN\|sp\|P76264\|MNTP_ECO |
| 17614_chromosome | mntR | *Phytobacter diazotrophicus* | Pd-PT2 | | BNPBKH_01659 | BAC0253\|mntR\|sp\|P0A9F1\|MNTR_ECOLI | 89.542 | 153 | 15 | 1 | 1 | 152 | 1 | 153 | 6,73E-81 | 269 | 97 | BAC0253\|mntR\|sp\|P0A9F1\|MNTR_ECOLI |
| 17614_chromosome | modA | *Phytobacter diazotrophicus* | Pd-PT2 | | BNPBKH_01917 | BAC0609\|modA\|sp\|P37329\|MODA_ECOLI | 83.529 | 255 | 42 | 0 | 1 | 255 | 1 | 255 | 2,40E-144 | 441 | 99 | BAC0609\|modA\|sp\|P37329\|MODA_ECOLI |
| 17614_chromosome | modB | *Phytobacter diazotrophicus* | Pd-PT2 | | BNPBKH_01918 | BAC0610\|modB\|sp\|P0AF01\|MODB_ECOLI | 91.703 | 229 | 19 | 0 | 1 | 229 | 1 | 229 | 1.23e-140 | 388 | 100 | BAC0610\|modB\|sp\|P0AF01\|MODB_ECOLI |

| | | | | | | | | | | | | | | | | | |
|---|---|---|---|---|---|---|---|---|---|---|---|---|---|---|---|---|---|
| 17614_chromosome | modC | *Phytobacter diazotrophicus* | Pd-PT2 | BNPBKH_01919 | BAC0611\|modC\|sp\|P09833\|MODC_ECOLI | 85.795 | 352 | 50 | 0 | 1 | 352 | 1 | 352 | 0 | 582 | 100 | BAC0611\|modC\|sp\|P09833\|MODC_ECOLI |
| 17614_chromosome | modE | *Phytobacter diazotrophicus* | Pd-PT2 | BNPBKH_01914 | BAC0608\|modE\|sp\|P0A9G8\|MODE_ECOLI | 82.443 | 262 | 46 | 0 | 1 | 262 | 1 | 262 | 6.65e-142 | 394 | 100 | BAC0608\|modE\|sp\|P0A9G8\|MODE_ECOLI |
| 17614_chromosome | ncrA | *Phytobacter diazotrophicus* | Pd-PT2 | BNPBKH_02588 | BAC0263\|ncrA\|tr\|Q06VT3\|Q06VT3_9BACT | 100 | 432 | 0 | 0 | 1 | 432 | 1 | 432 | 0 | 865 | 100 | BAC0263\|ncrA\|tr\|Q06VT3\|Q06VT3_9BACT |
| 17614_chromosome | ncrB | *Phytobacter diazotrophicus* | Pd-PT2 | BNPBKH_02589 | BAC0264\|ncrB\|tr\|Q06VT2\|Q06VT2_9BACT | 100 | 89 | 0 | 0 | 1 | 89 | 1 | 89 | 1.15e-61 | 177 | 100 | BAC0264\|ncrB\|tr\|Q06VT2\|Q06VT2_9BACT |
| 17614_chromosome | ncrC | *Phytobacter diazotrophicus* | Pd-PT2 | BNPBKH_02590 | BAC0265\|ncrC\|tr\|D5CKG5\|D5CKG5_ENTCC | 100 | 376 | 0 | 0 | 1 | 376 | 1 | 376 | 0 | 768 | 100 | BAC0265\|ncrC\|tr\|D5CKG5\|D5CKG5_ENTCC |
| 17614_chromosome | ncrY | *Phytobacter diazotrophicus* | Pd-PT2 | BNPBKH_02591 | BAC0266\|ncrY\|tr\|Q06VT0\|Q06VT0_9BACT | 100 | 136 | 0 | 0 | 1 | 136 | 5 | 140 | 1,67E-85 | 282 | 100 | BAC0266\|ncrY\|tr\|Q06VT0\|Q06VT0_9BACT |
| 17614_chromosome | nfsA | *Phytobacter diazotrophicus* | Pd-PT2 | BNPBKH_03878 | BAC0540\|nfsA\|sp\|P17117\|NFSA_ECOLI | 81.667 | 240 | 44 | 0 | 1 | 240 | 1 | 240 | 5,54E-129 | 397 | 100 | BAC0540\|nfsA\|sp\|P17117\|NFSA_ECOLI |
| 17614_chromosome | nikA | *Phytobacter diazotrophicus* | Pd-PT2 | BNPBKH_01901 | BAC0270\|nikA\|sp\|P33590\|NIKA_ECOLI | 80.88 | 523 | 100 | 0 | 1 | 523 | 2 | 524 | 0 | 899 | 100 | BAC0270\|nikA\|sp\|P33590\|NIKA_ECOLI |
| 17614_chromosome | nikB | *Phytobacter diazotrophicus* | Pd-PT2 | BNPBKH_01900 | BAC0271\|nikB\|sp\|P33591\|NIKB_ECOLI | 84.395 | 314 | 49 | 0 | 1 | 314 | 1 | 314 | 0 | 549 | 100 | BAC0271\|nikB\|sp\|P33591\|NIKB_ECOLI |
| 17614_chromosome | nikC | *Phytobacter diazotrophicus* | Pd-PT2 | BNPBKH_01899 | BAC0272\|nikC\|sp\|P0AFA9\|NIKC_ECOLI | 84.477 | 277 | 43 | 0 | 1 | 277 | 1 | 277 | 5.59e-163 | 449 | 100 | BAC0272\|nikC\|sp\|P0AFA9\|NIKC_ECOLI |
| 17614_chromosome | nikR | *Phytobacter diazotrophicus* | Pd-PT2 | BNPBKH_01896 | BAC0275\|nikR\|sp\|P0A6Z6\|NIKR_ECOLI | 82.576 | 132 | 23 | 0 | 1 | 132 | 1 | 132 | 1.74e-68 | 199 | 89 | BAC0275\|nikR\|sp\|P0A6Z6\|NIKR_ECOLI |
| 17614_chromosome | oqxA | *Phytobacter diazotrophicus* | Pd-PT2 | BNPBKH_02955 | BAC0294\|oqxA\|tr\|Q69HW3\|Q69HW3_ECOL | 90.537 | 391 | 37 | 0 | 1 | 391 | 1 | 391 | 0 | 683 | 100 | BAC0294\|oqxA\|tr\|Q69HW3\|Q69HW3_ECOLX |
| 17614_chromosome | oqxB | *Phytobacter diazotrophicus* | Pd-PT2 | BNPBKH_02956 | BAC0295\|oqxB\|tr\|Q69HW2\|Q69HW2_ECOL | 96.952 | 1050 | 32 | 0 | 1 | 1050 | 1 | 1050 | 0 | 2056 | 100 | BAC0295\|oqxB\|tr\|Q69HW2\|Q69HW2_ECOLX |
| 17614_chromosome | ostA/lptD | *Phytobacter diazotrophicus* | Pd-PT2 | BNPBKH_05166 | BAC0296\|ostA/lptD\|sp\|P31554\|LPTD_ECOLI | 81.783 | 785 | 138 | 4 | 9 | 789 | 1 | 784 | 0 | 1358 | 99 | BAC0296\|ostA/lptD\|sp\|P31554\|LPTD_ECOLI |
| 17614_chromosome | oxyRkp | *Phytobacter diazotrophicus* | Pd-PT2 | BNPBKH_04551 | BAC0536\|oxyRkp\|tr\|C4WZN6\|C4WZN6_KLE | 97.705 | 305 | 7 | 0 | 1 | 305 | 1 | 305 | 0 | 611 | 100 | BAC0536\|oxyRkp\|tr\|C4WZN6\|C4WZN6_KLEP |
| 17614_chromosome | pcoA | *Phytobacter diazotrophicus* | Pd-PT2 | BNPBKH_00060 | BAC0303\|pcoA\|sp\|Q47452\|PCOA_ECOLX | 100 | 605 | 0 | 0 | 1 | 605 | 1 | 605 | 0 | 1255 | 100 | BAC0303\|pcoA\|sp\|Q47452\|PCOA_ECOLX |
| 17614_chromosome | pcoB | *Phytobacter diazotrophicus* | Pd-PT2 | BNPBKH_00061 | BAC0304\|pcoB\|sp\|Q47453\|PCOB_ECOLX | 99.662 | 296 | 1 | 0 | 3 | 298 | 1 | 296 | 0 | 605 | 99 | BAC0304\|pcoB\|sp\|Q47453\|PCOB_ECOLX |
| 17614_chromosome | pcoC | *Phytobacter diazotrophicus* | Pd-PT2 | BNPBKH_00062 | BAC0305\|pcoC\|sp\|Q47454\|PCOC_ECOLX | 100 | 126 | 0 | 0 | 1 | 126 | 1 | 126 | 1,04E-75 | 256 | 100 | BAC0305\|pcoC\|sp\|Q47454\|PCOC_ECOLX |
| 17614_chromosome | pcoD | *Phytobacter diazotrophicus* | Pd-PT2 | BNPBKH_00063 | BAC0306\|pcoD\|sp\|Q47455\|PCOD_ECOLX | 100 | 309 | 0 | 0 | 1 | 309 | 1 | 309 | 0 | 612 | 100 | BAC0306\|pcoD\|sp\|Q47455\|PCOD_ECOLX |
| 17614_chromosome | pcoE | *Phytobacter diazotrophicus* | Pd-PT2 | BNPBKH_00066 | BAC0307\|pcoE\|sp\|Q47459\|PCOE_ECOLX | 90.972 | 144 | 13 | 0 | 1 | 144 | 1 | 144 | 1.94e-83 | 237 | 100 | BAC0307\|pcoE\|sp\|Q47459\|PCOE_ECOLX |
| 17614_chromosome | pcoR | *Phytobacter diazotrophicus* | Pd-PT2 | BNPBKH_00064 | BAC0308\|pcoR\|sp\|Q47456\|PCOR_ECOLX | 100 | 226 | 0 | 0 | 1 | 226 | 1 | 226 | 6,75E-153 | 457 | 100 | BAC0308\|pcoR\|sp\|Q47456\|PCOR_ECOLX |
| 17614_chromosome | pcoS | *Phytobacter diazotrophicus* | Pd-PT2 | BNPBKH_00065 | BAC0309\|pcoS\|sp\|Q47457\|PCOS_ECOLX | 98.712 | 466 | 6 | 0 | 1 | 466 | 1 | 466 | 0 | 945 | 100 | BAC0309\|pcoS\|sp\|Q47457\|PCOS_ECOLX |
| 17614_chromosome | phoB | *Phytobacter diazotrophicus* | Pd-PT2 | BNPBKH_01283 | BAC0530\|phoB\|tr\|C4X6T6\|C4X6T6_KLEPN | 90.991 | 222 | 20 | 0 | 1 | 222 | 15 | 236 | 3,26E-136 | 417 | 99 | BAC0530\|phoB\|tr\|C4X6T6\|C4X6T6_KLEPN |
| 17614_chromosome | phoR | *Phytobacter diazotrophicus* | Pd-PT2 | BNPBKH_01284 | BAC0531\|phoR\|tr\|C4X6T5\|C4X6T5_KLEPN | 81.59 | 478 | 87 | 1 | 1 | 477 | 5 | 482 | 0 | 827 | 99 | BAC0531\|phoR\|tr\|C4X6T5\|C4X6T5_KLEPN |
| 17614_chromosome | pitA | *Phytobacter diazotrophicus* | Pd-PT2 | BNPBKH_03154 | BAC0312\|pitA\|sp\|P0AFJ7\|PITA_ECOLI | 85.972 | 499 | 69 | 1 | 1 | 498 | 1 | 499 | 0 | 846 | 100 | BAC0312\|pitA\|sp\|P0AFJ7\|PITA_ECOLI |
| 17614_chromosome | pstA | *Phytobacter diazotrophicus* | Pd-PT2 | BNPBKH_04709 | BAC0315\|pstA\|sp\|P07654\|PSTA_ECOLI | 91.525 | 295 | 25 | 0 | 1 | 295 | 1 | 295 | 0 | 544 | 100 | BAC0315\|pstA\|sp\|P07654\|PSTA_ECOLI |
| 17614_chromosome | pstB | *Phytobacter diazotrophicus* | Pd-PT2 | BNPBKH_04710 | BAC0316\|pstB\|sp\|P0AAH0\|PSTB_ECOLI | 97.276 | 257 | 7 | 0 | 1 | 257 | 1 | 257 | 0 | 526 | 100 | BAC0316\|pstB\|sp\|P0AAH0\|PSTB_ECOLI |
| 17614_chromosome | pstC | *Phytobacter diazotrophicus* | Pd-PT2 | BNPBKH_04708 | BAC0317\|pstC\|sp\|P0AGH8\|PSTC_ECOLI | 94.984 | 319 | 16 | 0 | 1 | 319 | 1 | 319 | 0 | 594 | 100 | BAC0317\|pstC\|sp\|P0AGH8\|PSTC_ECOLI |
| 17614_chromosome | pstS | *Phytobacter diazotrophicus* | Pd-PT2 | BNPBKH_04707 | BAC0318\|pstS\|sp\|P0AG82\|PSTS_ECOLI | 87.861 | 346 | 42 | 0 | 1 | 346 | 1 | 346 | 0 | 602 | 100 | BAC0318\|pstS\|sp\|P0AG82\|PSTS_ECOLI |
| 17614_chromosome | rcnR/yohL | *Phytobacter diazotrophicus* | Pd-PT2 | BNPBKH_04358 | BAC0332\|rcnR/yohL\|sp\|P64530\|RCNR_ECO | 87.778 | 90 | 11 | 0 | 1 | 90 | 1 | 90 | 2,23E-39 | 161 | 100 | BAC0332\|rcnR/yohL\|sp\|P64530\|RCNR_ECOL |
| 17614_chromosome | robA | *Phytobacter diazotrophicus* | Pd-PT2 | BNPBKH_02168 | BAC0334\|robA\|sp\|P0ACI0\|ROB_ECOLI | 81.661 | 289 | 53 | 0 | 1 | 289 | 1 | 289 | 0 | 496 | 100 | BAC0334\|robA\|sp\|P0ACI0\|ROB_ECOLI |
| 17614_chromosome | rpoS | *Phytobacter diazotrophicus* | Pd-PT2 | BNPBKH_03341 | BAC0335\|rpoS\|sp\|P35540\|RPOS_SHIFL | 98.788 | 330 | 4 | 0 | 1 | 330 | 1 | 330 | 0 | 652 | 100 | BAC0335\|rpoS\|sp\|P35540\|RPOS_SHIFL |
| 17614_chromosome | silA | *Phytobacter diazotrophicus* | Pd-PT2 | BNPBKH_00053 | BAC0341\|silA\|sp\|Q9ZHC9\|SILA_SALTM | 99.237 | 1048 | 8 | 0 | 1 | 1048 | 1 | 1048 | 0 | 2106 | 100 | BAC0341\|silA\|sp\|Q9ZHC9\|SILA_SALTM |
| 17614_chromosome | silB | *Phytobacter diazotrophicus* | Pd-PT2 | BNPBKH_00052 | BAC0342\|silB\|sp\|Q9ZHD0\|SILB_SALTM | 96.977 | 430 | 13 | 0 | 1 | 430 | 1 | 430 | 0 | 862 | 100 | BAC0342\|silB\|sp\|Q9ZHD0\|SILB_SALTM |
| 17614_chromosome | silC | *Phytobacter diazotrophicus* | Pd-PT2 | BNPBKH_00050 | BAC0343\|silC\|sp\|Q9ZHD2\|SILC_SALTM | 99.349 | 461 | 3 | 0 | 1 | 461 | 1 | 461 | 0 | 931 | 100 | BAC0343\|silC\|sp\|Q9ZHD2\|SILC_SALTM |
| 17614_chromosome | silE | *Phytobacter diazotrophicus* | Pd-PT2 | BNPBKH_00047 | BAC0344\|silE\|sp\|Q9Z4N3\|SILE_SALTM | 92.308 | 143 | 11 | 0 | 1 | 143 | 1 | 143 | 6,07E-81 | 268 | 100 | BAC0344\|silE\|sp\|Q9Z4N3\|SILE_SALTM |
| 17614_chromosome | silF | *Phytobacter diazotrophicus* | Pd-PT2 | BNPBKH_00051 | tr\|R4WBT7\|R4WBT7_KLEPN | 99.145 | 117 | 1 | 0 | 1 | 117 | 1 | 117 | 1.41e-84 | 237 | 100 | tr\|R4WBT7\|R4WBT7_KLEPN |
| 17614_chromosome | silP | *Phytobacter diazotrophicus* | Pd-PT2 | BNPBKH_00055 | BAC0346\|silP\|sp\|Q9ZHC7\|SILP_SALTM | 96.324 | 816 | 27 | 2 | 1 | 815 | 11 | 824 | 0 | 1590 | 100 | BAC0346\|silP\|sp\|Q9ZHC7\|SILP_SALTM |
| 17614_chromosome | silR | *Phytobacter diazotrophicus* | Pd-PT2 | BNPBKH_00049 | BAC0347\|silR\|sp\|Q9ZHD3\|SILR_SALTM | 95.175 | 228 | 9 | 2 | 1 | 226 | 1 | 228 | 1,20E-138 | 424 | 100 | BAC0347\|silR\|sp\|Q9ZHD3\|SILR_SALTM |
| 17614_chromosome | silS | *Phytobacter diazotrophicus* | Pd-PT2 | BNPBKH_00048 | BAC0348\|silS\|sp\|Q9ZHD4\|SILS_SALTM | 93.737 | 495 | 27 | 3 | 1 | 491 | 1 | 495 | 0 | 932 | 100 | BAC0348\|silS\|sp\|Q9ZHD4\|SILS_SALTM |
| 17614_chromosome | smdA | *Phytobacter diazotrophicus* | Pd-PT2 | BNPBKH_02444 | BAC0353\|smdA\|tr\|A7VN01\|A7VN01_SERMA | 81.261 | 587 | 110 | 0 | 1 | 587 | 1 | 587 | 0 | 951 | 100 | BAC0353\|smdA\|tr\|A7VN01\|A7VN01_SERMA |
| 17614_chromosome | sodA | *Phytobacter diazotrophicus* | Pd-PT2 | BNPBKH_04610 | BAC0368\|sodA\|sp\|P00448\|SODM_ECOLI | 97.087 | 206 | 6 | 0 | 1 | 206 | 1 | 206 | 1,32E-136 | 417 | 100 | BAC0368\|sodA\|sp\|P00448\|SODM_ECOLI |
| 17614_chromosome | sodB | *Phytobacter diazotrophicus* | Pd-PT2 | BNPBKH_03426 | BAC0707\|sodB\|sp\|P0AGD3\|SODF_ECOLI | 90.674 | 193 | 18 | 0 | 1 | 193 | 1 | 193 | 2,05E-117 | 367 | 100 | BAC0707\|sodB\|sp\|P0AGD3\|SODF_ECOLI |
| 17614_chromosome | soxR | *Phytobacter diazotrophicus* | Pd-PT2 | BNPBKH_03943 | BAC0370\|soxR\|sp\|P0ACS2\|SOXR_ECOLI | 88.816 | 152 | 17 | 0 | 1 | 152 | 1 | 152 | 7,89E-86 | 281 | 100 | BAC0370\|soxR\|sp\|P0ACS2\|SOXR_ECOLI |
| 17614_chromosome | soxS | *Phytobacter diazotrophicus* | Pd-PT2 | BNPBKH_03944 | BAC0371\|soxS\|sp\|P0A9E2\|SOXS_ECOLI | 90.476 | 105 | 10 | 0 | 1 | 105 | 1 | 105 | 3.8e-69 | 197 | 98 | BAC0371\|soxS\|sp\|P0A9E2\|SOXS_ECOLI |
| 17614_chromosome | sugE | *Phytobacter diazotrophicus* | Pd-PT2 | BNPBKH_05676 | BAC0378\|sugE\|sp\|P69937\|SUGE_ECOLI | 87.5 | 104 | 13 | 0 | 1 | 104 | 1 | 104 | 3.32e-59 | 172 | 99 | BAC0378\|sugE\|sp\|P69937\|SUGE_ECOLI |
| 17614_chromosome | tolC | *Phytobacter diazotrophicus* | Pd-PT2 | BNPBKH_01110 | BAC0393\|tolC\|sp\|P02930\|TOLC_ECOLI | 86.57 | 484 | 61 | 2 | 1 | 480 | 1 | 484 | 0 | 823 | 99 | BAC0393\|tolC\|sp\|P02930\|TOLC_ECOLI |
| 17614_chromosome | ychH | *Phytobacter diazotrophicus* | Pd-PT2 | BNPBKH_05713 | BAC0434\|ychH\|sp\|P0AB49\|YCHH_ECOLI | 86.957 | 92 | 11 | 1 | 1 | 91 | 1 | 92 | 1,89E-30 | 139 | 100 | BAC0434\|ychH\|sp\|P0AB49\|YCHH_ECOLI |
| 17614_chromosome | yieF | *Phytobacter diazotrophicus* | Pd-PT2 | BNPBKH_04717 | BAC0541\|yieF\|sp\|P0AGE6\|YIEF_ECOLI | 86.631 | 187 | 25 | 0 | 1 | 187 | 1 | 187 | 2.62e-122 | 338 | 99 | BAC0541\|yieF\|sp\|P0AGE6\|YIEF_ECOLI |
| 17614_chromosome | zntR/yhdM | *Phytobacter diazotrophicus* | Pd-PT2 | BNPBKH_00350 | BAC0462\|zntR/yhdM\|sp\|P0ACS5\|ZNTR_ECO | 86.861 | 137 | 18 | 0 | 1 | 137 | 1 | 137 | 9.85e-90 | 252 | 99 | BAC0462\|zntR/yhdM\|sp\|P0ACS5\|ZNTR_ECO |
| 17614_chromosome | znuB/yebI | *Phytobacter diazotrophicus* | Pd-PT2 | BNPBKH_05557 | BAC0464\|znuB/yebI\|sp\|P39832\|ZNUB_ECOL | 93.487 | 261 | 17 | 0 | 1 | 261 | 1 | 261 | 2,13E-159 | 479 | 100 | BAC0464\|znuB/yebI\|sp\|P39832\|ZNUB_ECOLI |
| 17614_chromosome | znuC/yebM | *Phytobacter diazotrophicus* | Pd-PT2 | BNPBKH_05556 | BAC0465\|znuC/yebM\|sp\|P0A9X1\|ZNUC_EC | 88.4 | 250 | 29 | 0 | 1 | 250 | 1 | 250 | 5,21E-150 | 452 | 99 | BAC0465\|znuC/yebM\|sp\|P0A9X1\|ZNUC_ECO |
| 17614_chromosome | zraR/hydH | *Phytobacter diazotrophicus* | Pd-PT2 | BNPBKH_00078 | BAC0467\|zraR/hydH\|sp\|P14375\|ZRAR_ECO | 83.521 | 443 | 71 | 1 | 1 | 443 | 1 | 441 | 0 | 746 | 100 | BAC0467\|zraR/hydH\|sp\|P14375\|ZRAR_ECOL |
| 17614_chromosome | zraR/hydH | *Phytobacter diazotrophicus* | Pd-PT2 | BNPBKH_04115 | BAC0467\|zraR/hydH\|sp\|P14375\|ZRAR_ECO | 87.5 | 8 | 1 | 0 | 6 | 13 | 320 | 327 | 6 | 18.1 | 93 | BAC0467\|zraR/hydH\|sp\|P14375\|ZRAR_ECOL |
| 17614_chromosome | zupT/ygiE | *Phytobacter diazotrophicus* | Pd-PT2 | BNPBKH_01114 | BAC0469\|zupT/ygiE\|sp\|P0A8H3\|ZUPT_ECO | 88.803 | 259 | 27 | 1 | 1 | 259 | 1 | 257 | 9,00E-142 | 431 | 100 | BAC0469\|zupT/ygiE\|sp\|P0A8H3\|ZUPT_ECOL |
| 17614_chromosome | zur/yjbK | *Phytobacter diazotrophicus* | Pd-PT2 | BNPBKH_03963 | BAC0470\|zur/yjbK\|sp\|P0AC51\|ZUR_ECOLI | 88.304 | 171 | 20 | 0 | 1 | 171 | 1 | 171 | 2.17e-114 | 317 | 100 | BAC0470\|zur/yjbK\|sp\|P0AC51\|ZUR_ECOLI |
| 17956_chromosome | acrA | *Phytobacter diazotrophicus* | Pd-PT5 | MJBCEP_00722 | BAC0005\|acrA\|sp\|P0AE06\|ACRA_ECOLI | 84.171 | 398 | 62 | 1 | 1 | 398 | 1 | 397 | 0 | 642 | 100 | BAC0005\|acrA\|sp\|P0AE06\|ACRA_ECOLI |
| 17956_chromosome | acrB | *Phytobacter diazotrophicus* | Pd-PT5 | MJBCEP_00723 | BAC0006\|acrB\|sp\|P31224\|ACRB_ECOLI | 89.323 | 1049 | 112 | 0 | 1 | 1049 | 1 | 1049 | 0 | 1910 | 100 | BAC0006\|acrB\|sp\|P31224\|ACRB_ECOLI |
| 17956_chromosome | acrD | *Phytobacter diazotrophicus* | Pd-PT5 | MJBCEP_03502 | BAC0563\|acrD\|tr\|Q8ZN77\|Q8ZN77_SALTY | 90.821 | 1035 | 95 | 0 | 1 | 1035 | 1 | 1035 | 0 | 1950 | 99 | BAC0563\|acrD\|tr\|Q8ZN77\|Q8ZN77_SALTY |
| 17956_chromosome | actP/yjcG | *Phytobacter diazotrophicus* | Pd-PT5 | MJBCEP_01559 | BAC0564\|actP/yjcG\|sp\|P32705\|ACTP_ECOL | 90.893 | 549 | 50 | 0 | 1 | 549 | 1 | 549 | 0 | 1010 | 100 | BAC0564\|actP/yjcG\|sp\|P32705\|ACTP_ECOLI |
| 17956_chromosome | arsB | *Phytobacter diazotrophicus* | Pd-PT5 | MJBCEP_04413 | BAC0577\|arsB\|sp\|P74985\|ARSB_YEREN | 89.977 | 429 | 43 | 0 | 1 | 429 | 1 | 429 | 0 | 764 | 100 | BAC0577\|arsB\|sp\|P74985\|ARSB_YEREN |
| 17956_chromosome | arsC | *Phytobacter diazotrophicus* | Pd-PT5 | MJBCEP_04414 | BAC0584\|arsC\|sp\|O50595\|ARSC_ACIMA | 82.979 | 141 | 24 | 0 | 1 | 141 | 1 | 141 | 2.7e-90 | 254 | 100 | BAC0584\|arsC\|sp\|O50595\|ARSC_ACIMA |
| 17956_chromosome | arsC | *Phytobacter diazotrophicus* | Pd-PT5 | MJBCEP_04703 | BAC0584\|arsC\|sp\|O50595\|ARSC_ACIMA | 92.199 | 141 | 11 | 0 | 1 | 141 | 1 | 141 | 3,26E-80 | 269 | 100 | BAC0584\|arsC\|sp\|O50595\|ARSC_ACIMA |
| 17956_chromosome | arsH | *Phytobacter diazotrophicus* | Pd-PT5 | MJBCEP_04411 | BAC0034\|arsH\|tr\|E8PS81\|E8PS81_YERPE | 92.241 | 232 | 18 | 0 | 1 | 232 | 1 | 232 | 7,10E-150 | 450 | 100 | BAC0034\|arsH\|tr\|E8PS81\|E8PS81_YERPE |
| 17956_chromosome | arsR | *Phytobacter diazotrophicus* | Pd-PT5 | MJBCEP_04412 | BAC0588\|arsR\|tr\|P74986\|P74986_YEREN | 82.178 | 101 | 17 | 1 | 1 | 100 | 1 | 101 | 9.43e-59 | 172 | 94 | BAC0588\|arsR\|tr\|P74986\|P74986_YEREN |
| 17956_chromosome | baeR | *Phytobacter diazotrophicus* | Pd-PT5 | MJBCEP_03830 | BAC0039\|baeR\|sp\|P69228\|BAER_ECOLI | 93.333 | 240 | 16 | 0 | 1 | 240 | 1 | 240 | 2,21E-152 | 459 | 100 | BAC0039\|baeR\|sp\|P69228\|BAER_ECOLI |
| 17956_chromosome | bcr | *Phytobacter diazotrophicus* | Pd-PT5 | MJBCEP_03739 | BAC0041\|bcr\|sp\|P28246\|BCR_ECOLI | 85.859 | 396 | 56 | 0 | 1 | 396 | 1 | 396 | 0 | 661 | 99 | BAC0041\|bcr\|sp\|P28246\|BCR_ECOLI |
| 17956_chromosome | bhsA/ycfR/com | *Phytobacter diazotrophicus* | Pd-PT5 | MJBCEP_04173 | BAC0049\|bhsA/ycfR/comC\|sp\|P0AB40\|BHSA | 80 | 85 | 17 | 0 | 1 | 85 | 1 | 85 | 3,83E-31 | 140 | 100 | BAC0049\|bhsA/ycfR/comC\|sp\|P0AB40\|BHSA_ |
| 17956_chromosome | copA | *Phytobacter diazotrophicus* | Pd-PT5 | MJBCEP_00701 | BAC0725\|copA\|sp\|Q59385\|COPA_ECOLI | 84.892 | 834 | 125 | 1 | 1 | 833 | 1 | 834 | 0 | 1388 | 100 | BAC0725\|copA\|sp\|Q59385\|COPA_ECOLI |
| 17956_chromosome | corA | *Phytobacter diazotrophicus* | Pd-PT5 | MJBCEP_01734 | BAC0641\|corA\|sp\|P0A2R8\|CORA_SALTY | 95.253 | 316 | 15 | 0 | 1 | 316 | 1 | 316 | 0 | 616 | 100 | BAC0641\|corA\|sp\|P0A2R8\|CORA_SALTY |
| 17956_chromosome | corC | *Phytobacter diazotrophicus* | Pd-PT5 | MJBCEP_00351 | BAC0088\|corC\|sp\|P0A2L3\|CORC_SALTY | 93.836 | 292 | 17 | 1 | 1 | 291 | 1 | 292 | 0 | 529 | 100 | BAC0088\|corC\|sp\|P0A2L3\|CORC_SALTY |
| 17956_chromosome | corD | *Phytobacter diazotrophicus* | Pd-PT5 | MJBCEP_01171 | BAC0644\|corD\|sp\|Q56017\|APAG_SALTY | 85.6 | 125 | 18 | 0 | 1 | 125 | 1 | 125 | 1,25E-61 | 221 | 100 | BAC0644\|corD\|sp\|Q56017\|APAG_SALTY |
| 17956_chromosome | cpxA | *Phytobacter diazotrophicus* | Pd-PT5 | MJBCEP_01859 | BAC0532\|cpxA\|tr\|C4WZK5\|C4WZK5_KLEPN | 94.53 | 457 | 25 | 0 | 1 | 457 | 1 | 457 | 0 | 822 | 100 | BAC0532\|cpxA\|tr\|C4WZK5\|C4WZK5_KLEPN |
| 17956_chromosome | cpxR | *Phytobacter diazotrophicus* | Pd-PT5 | MJBCEP_01858 | BAC0533\|cpxR\|tr\|C4WZK6\|C4WZK6_KLEPN | 96.121 | 232 | 9 | 0 | 1 | 232 | 1 | 232 | 4.62e-155 | 425 | 100 | BAC0533\|cpxR\|tr\|C4WZK6\|C4WZK6_KLEPN |
| 17956_chromosome | cueR/ybbI | *Phytobacter diazotrophicus* | Pd-PT5 | MJBCEP_00700 | BAC0105\|cueR/ybbI\|sp\|P0A9G4\|CUER_ECO | 83.582 | 134 | 22 | 0 | 1 | 134 | 1 | 134 | 2.35e-85 | 241 | 97 | BAC0105\|cueR/ybbI\|sp\|P0A9G4\|CUER_ECOL |
| 17956_chromosome | cutA | *Phytobacter diazotrophicus* | Pd-PT5 | MJBCEP_01525 | BAC0113\|cutA\|sp\|P69488\|CUTA_ECOLI | 80.392 | 102 | 20 | 0 | 6 | 107 | 11 | 112 | 8.94e-61 | 177 | 95 | BAC0113\|cutA\|sp\|P69488\|CUTA_ECOLI |
| 17956_chromosome | cutE/lnt | *Phytobacter diazotrophicus* | Pd-PT5 | MJBCEP_00352 | BAC0115\|cutE/lnt\|sp\|P23930\|LNT_ECOLI | 83.203 | 512 | 86 | 0 | 1 | 512 | 1 | 512 | 0 | 881 | 100 | BAC0115\|cutE/lnt\|sp\|P23930\|LNT_ECOLI |
| 17956_chromosome | dsbA | *Phytobacter diazotrophicus* | Pd-PT5 | MJBCEP_01927 | BAC0136\|dsbA\|sp\|P0AEG4\|DSBA_ECOLI | 81.25 | 208 | 38 | 1 | 1 | 207 | 1 | 208 | 4.14e-131 | 362 | 100 | BAC0136\|dsbA\|sp\|P0AEG4\|DSBA_ECOLI |
| 17956_chromosome | dsbB | *Phytobacter diazotrophicus* | Pd-PT5 | MJBCEP_05644 | BAC0137\|dsbB\|sp\|P0A6M2\|DSBB_ECOLI | 82.955 | 176 | 30 | 0 | 1 | 176 | 1 | 176 | 1.18e-112 | 313 | 100 | BAC0137\|dsbB\|sp\|P0A6M2\|DSBB_ECOLI |
| 17956_chromosome | dsbC | *Phytobacter diazotrophicus* | Pd-PT5 | MJBCEP_03025 | BAC0138\|dsbC\|sp\|P0AEG6\|DSBC_ECOLI | 82.278 | 237 | 41 | 1 | 1 | 237 | 1 | 236 | 5,42E-135 | 412 | 100 | BAC0138\|dsbC\|sp\|P0AEG6\|DSBC_ECOLI |
| 17956_chromosome | emmdR | *Phytobacter diazotrophicus* | Pd-PT5 | MJBCEP_03976 | BAC0146\|emmdR\|tr\|D5CJ69\|D5CJ69_ENTC | 89.76 | 459 | 47 | 0 | 1 | 459 | 1 | 459 | 0 | 827 | 99 | BAC0146\|emmdR\|tr\|D5CJ69\|D5CJ69_ENTCC |
| 17956_chromosome | emrA | *Phytobacter diazotrophicus* | Pd-PT5 | MJBCEP_03261 | BAC0147\|emrA\|sp\|P27303\|EMRA_ECOLI | 83.077 | 390 | 66 | 0 | 1 | 390 | 1 | 390 | 0 | 659 | 100 | BAC0147\|emrA\|sp\|P27303\|EMRA_ECOLI |
| 17956_chromosome | emrB | *Phytobacter diazotrophicus* | Pd-PT5 | MJBCEP_03260 | BAC0148\|emrB\|sp\|P0AEJ0\|EMRB_ECOLI | 93.825 | 502 | 31 | 0 | 1 | 502 | 1 | 502 | 0 | 938 | 98 | BAC0148\|emrB\|sp\|P0AEJ0\|EMRB_ECOLI |
| 17956_chromosome | emrD | *Phytobacter diazotrophicus* | Pd-PT5 | MJBCEP_02009 | BAC0149\|emrD\|sp\|P31442\|EMRD_ECOLI | 82.564 | 390 | 68 | 0 | 1 | 390 | 1 | 390 | 0 | 567 | 94 | BAC0149\|emrD\|sp\|P31442\|EMRD_ECOLI |
| 17956_chromosome | emrR | *Phytobacter diazotrophicus* | Pd-PT5 | MJBCEP_03262 | BAC0559\|emrR\|sp\|P0ACR9\|MPRA_ECOLI | 91.429 | 175 | 15 | 0 | 1 | 175 | 1 | 175 | 1,52E-105 | 335 | 99 | BAC0559\|emrR\|sp\|P0ACR9\|MPRA_ECOLI |
| 17956_chromosome | fabI | *Phytobacter diazotrophicus* | Pd-PT5 | MJBCEP_05248 | BAC0156\|fabI\|sp\|P0AEK4\|FABI_ECOLI | 93.893 | 262 | 16 | 0 | 1 | 262 | 1 | 262 | 0 | 510 | 100 | BAC0156\|fabI\|sp\|P0AEK4\|FABI_ECOLI |
| 17956_chromosome | fieF/yiip | *Phytobacter diazotrophicus* | Pd-PT5 | MJBCEP_01856 | BAC0167\|fieF/yiip\|sp\|P69380\|FIEF_ECOLI | 88.356 | 292 | 34 | 0 | 1 | 292 | 1 | 292 | 0 | 516 | 99 | BAC0167\|fieF/yiip\|sp\|P69380\|FIEF_ECOLI |
| 17956_chromosome | glpF | *Phytobacter diazotrophicus* | Pd-PT5 | MJBCEP_01843 | BAC0181\|glpF\|sp\|P0AER0\|GLPF_ECOLI | 89.362 | 282 | 29 | 1 | 1 | 282 | 1 | 281 | 0 | 515 | 100 | BAC0181\|glpF\|sp\|P0AER0\|GLPF_ECOLI |
| 17956_chromosome | ibpA | *Phytobacter diazotrophicus* | Pd-PT5 | MJBCEP_01999 | BAC0194\|ibpA\|sp\|P0C054\|IBPA_ECOLI | 94.161 | 137 | 8 | 0 | 1 | 137 | 1 | 137 | 9,34E-80 | 265 | 100 | BAC0194\|ibpA\|sp\|P0C054\|IBPA_ECOLI |
| 17956_chromosome | ibpB | *Phytobacter diazotrophicus* | Pd-PT5 | MJBCEP_02000 | BAC0195\|ibpB\|sp\|P0C058\|IBPB_ECOLI | 80.282 | 142 | 28 | 0 | 1 | 142 | 1 | 142 | 9.79e-86 | 242 | 100 | BAC0195\|ibpB\|sp\|P0C058\|IBPB_ECOLI |
| 17956_chromosome | iclR | *Phytobacter diazotrophicus* | Pd-PT5 | MJBCEP_01628 | BAC0196\|iclR\|sp\|P16528\|ICLR_ECOLI | 87.591 | 274 | 34 | 0 | 1 | 274 | 1 | 274 | 0 | 497 | 99 | BAC0196\|iclR\|sp\|P16528\|ICLR_ECOLI |

| | | | | | | | | | | | | | | | | | | |
|---|---|---|---|---|---|---|---|---|---|---|---|---|---|---|---|---|---|---|
| 17956_chromosome | kexD | *Phytobacter diazotrophicus* | Pd-PT5 | | MJBCEP_04562 | BAC0492\|kexD\|tr\|A6TA71\|A6TA71_KLEP7 | 86.017 | 1037 | 145 | 0 | 1 | 1037 | 1 | 1037 | 0 | 1834 | 99 | BAC0492\|kexD\|tr\|A6TA71\|A6TA71_KLEP7 |
| 17956_chromosome | kpnE | *Phytobacter diazotrophicus* | Pd-PT5 | | MJBCEP_04724 | BAC0476\|kpnE\|tr\|C4X7Z3\|C4X7Z3_KLEPN | 81.667 | 120 | 22 | 0 | 1 | 120 | 1 | 120 | 1.63e-65 | 189 | 100 | BAC0476\|kpnE\|tr\|C4X7Z3\|C4X7Z3_KLEPN |
| 17956_chromosome | kpnF | *Phytobacter diazotrophicus* | Pd-PT5 | | MJBCEP_04725 | BAC0477\|kpnF\|tr\|C4X7Z4\|C4X7Z4_KLEPN | 83.486 | 109 | 18 | 0 | 1 | 109 | 1 | 109 | 6.4e-63 | 182 | 100 | BAC0477\|kpnF\|tr\|C4X7Z4\|C4X7Z4_KLEPN |
| 17956_chromosome | kpnO | *Phytobacter diazotrophicus* | Pd-PT5 | | MJBCEP_03721 | BAC0529\|kpnO\|tr\|C4XBC3\|C4XBC3_KLEPN | 82.4 | 375 | 54 | 3 | 1 | 373 | 1 | 365 | 0 | 606 | 100 | BAC0529\|kpnO\|tr\|C4XBC3\|C4XBC3_KLEPN |
| 17956_chromosome | marA | *Phytobacter diazotrophicus* | Pd-PT5 | | MJBCEP_04938 | BAC0560\|marA\|sp\|P0ACH5\|MARA_ECOLI | 92.126 | 127 | 10 | 0 | 1 | 127 | 1 | 127 | 2,63E-71 | 245 | 100 | BAC0560\|marA\|sp\|P0ACH5\|MARA_ECOLI |
| 17956_chromosome | marR | *Phytobacter diazotrophicus* | Pd-PT5 | | MJBCEP_04939 | BAC0561\|marR\|sp\|P27245\|MARR_ECOLI | 87.5 | 144 | 18 | 0 | 11 | 154 | 1 | 144 | 5,68E-79 | 266 | 94 | BAC0561\|marR\|sp\|P27245\|MARR_ECOLI |
| 17956_chromosome | mdfA/cmr | *Phytobacter diazotrophicus* | Pd-PT5 | | MJBCEP_00160 | BAC0208\|mdfA/cmr\|sp\|P0AEY8\|MDFA_ECO | 87.042 | 409 | 53 | 0 | 1 | 409 | 1 | 409 | 0 | 714 | 99 | BAC0208\|mdfA/cmr\|sp\|P0AEY8\|MDFA_ECOL |
| 17956_chromosome | mdtB/yegN | *Phytobacter diazotrophicus* | Pd-PT5 | | MJBCEP_03834 | BAC0211\|mdtB/yegN\|sp\|P76398\|MDTB_ECO | 90.288 | 1040 | 101 | 0 | 1 | 1040 | 1 | 1040 | 0 | 1839 | 100 | BAC0211\|mdtB/yegN\|sp\|P76398\|MDTB_ECOL |
| 17956_chromosome | mdtC/yegO | *Phytobacter diazotrophicus* | Pd-PT5 | | MJBCEP_03833 | BAC0212\|mdtC/yegO\|sp\|P76399\|MDTC_ECO | 89.756 | 1025 | 105 | 0 | 1 | 1025 | 1 | 1025 | 0 | 1823 | 100 | BAC0212\|mdtC/yegO\|sp\|P76399\|MDTC_ECO |
| 17956_chromosome | mdtG/yceE | *Phytobacter diazotrophicus* | Pd-PT5 | | MJBCEP_04111 | BAC0215\|mdtG/yceE\|sp\|P25744\|MDTG_ECO | 83.168 | 404 | 68 | 0 | 2 | 405 | 5 | 408 | 0 | 660 | 99 | BAC0215\|mdtG/yceE\|sp\|P25744\|MDTG_ECO |
| 17956_chromosome | mdtK/ydhE | *Phytobacter diazotrophicus* | Pd-PT5 | | MJBCEP_04462 | BAC0218\|mdtK/ydhE\|sp\|P37340\|MDTK_ECO | 89.278 | 457 | 49 | 0 | 1 | 457 | 1 | 457 | 0 | 814 | 100 | BAC0218\|mdtK/ydhE\|sp\|P37340\|MDTK_ECOL |
| 17956_chromosome | mgtA | *Phytobacter diazotrophicus* | Pd-PT5 | | MJBCEP_01397 | BAC0087\|mgtA\|sp\|P0ABB8\|ATMA_ECOLI | 85.017 | 901 | 132 | 1 | 1 | 901 | 1 | 898 | 0 | 1599 | 100 | BAC0087\|mgtA\|sp\|P0ABB8\|ATMA_ECOLI |
| 17956_chromosome | mntH/yfeP | *Phytobacter diazotrophicus* | Pd-PT5 | | MJBCEP_03544 | BAC0251\|mntH/yfeP\|sp\|P0A769\|MNTH_ECO | 90.291 | 412 | 40 | 0 | 1 | 412 | 1 | 412 | 0 | 731 | 100 | BAC0251\|mntH/yfeP\|sp\|P0A769\|MNTH_ECOL |
| 17956_chromosome | mntP/yebN | *Phytobacter diazotrophicus* | Pd-PT5 | | MJBCEP_05670 | BAC0252\|mntP/yebN\|sp\|P76264\|MNTP_ECO | 82.796 | 186 | 32 | 0 | 1 | 186 | 1 | 186 | 2.72e-113 | 316 | 99 | BAC0252\|mntP/yebN\|sp\|P76264\|MNTP_ECO |
| 17956_chromosome | mntR | *Phytobacter diazotrophicus* | Pd-PT5 | | MJBCEP_00207 | BAC0253\|mntR\|sp\|P0A9F1\|MNTR_ECOLI | 89.542 | 153 | 15 | 1 | 1 | 152 | 1 | 153 | 6,73E-81 | 269 | 97 | BAC0253\|mntR\|sp\|P0A9F1\|MNTR_ECOLI |
| 17956_chromosome | modA | *Phytobacter diazotrophicus* | Pd-PT5 | | MJBCEP_00267 | BAC0609\|modA\|sp\|P37329\|MODA_ECOLI | 83.137 | 255 | 43 | 0 | 1 | 255 | 1 | 255 | 1,02E-143 | 439 | 99 | BAC0609\|modA\|sp\|P37329\|MODA_ECOLI |
| 17956_chromosome | modB | *Phytobacter diazotrophicus* | Pd-PT5 | | MJBCEP_00266 | BAC0610\|modB\|sp\|P0AF01\|MODB_ECOLI | 91.266 | 229 | 20 | 0 | 1 | 229 | 1 | 229 | 2,81E-124 | 387 | 100 | BAC0610\|modB\|sp\|P0AF01\|MODB_ECOLI |
| 17956_chromosome | modC | *Phytobacter diazotrophicus* | Pd-PT5 | | MJBCEP_00265 | BAC0611\|modC\|sp\|P09833\|MODC_ECOLI | 85.795 | 352 | 50 | 0 | 1 | 352 | 1 | 352 | 0 | 583 | 100 | BAC0611\|modC\|sp\|P09833\|MODC_ECOLI |
| 17956_chromosome | modE | *Phytobacter diazotrophicus* | Pd-PT5 | | MJBCEP_00270 | BAC0608\|modE\|sp\|P0A9G8\|MODE_ECOLI | 82.443 | 262 | 46 | 0 | 1 | 262 | 1 | 262 | 1.04e-141 | 394 | 100 | BAC0608\|modE\|sp\|P0A9G8\|MODE_ECOLI |
| 17956_chromosome | nfsA | *Phytobacter diazotrophicus* | Pd-PT5 | | MJBCEP_00140 | BAC0540\|nfsA\|sp\|P17117\|NFSA_ECOLI | 81.667 | 240 | 44 | 0 | 1 | 240 | 1 | 240 | 3,13E-128 | 398 | 100 | BAC0540\|nfsA\|sp\|P17117\|NFSA_ECOLI |
| 17956_chromosome | nikA | *Phytobacter diazotrophicus* | Pd-PT5 | | MJBCEP_02296 | BAC0270\|nikA\|sp\|P33590\|NIKA_ECOLI | 81.071 | 523 | 99 | 0 | 1 | 523 | 2 | 524 | 0 | 902 | 100 | BAC0270\|nikA\|sp\|P33590\|NIKA_ECOLI |
| 17956_chromosome | nikB | *Phytobacter diazotrophicus* | Pd-PT5 | | MJBCEP_02295 | BAC0271\|nikB\|sp\|P33591\|NIKB_ECOLI | 83.439 | 314 | 52 | 0 | 1 | 314 | 1 | 314 | 0 | 544 | 100 | BAC0271\|nikB\|sp\|P33591\|NIKB_ECOLI |
| 17956_chromosome | nikC | *Phytobacter diazotrophicus* | Pd-PT5 | | MJBCEP_02294 | BAC0272\|nikC\|sp\|P0AFA9\|NIKC_ECOLI | 84.477 | 277 | 43 | 0 | 1 | 277 | 1 | 277 | 5.59e-163 | 449 | 100 | BAC0272\|nikC\|sp\|P0AFA9\|NIKC_ECOLI |
| 17956_chromosome | nikR | *Phytobacter diazotrophicus* | Pd-PT5 | | MJBCEP_02291 | BAC0275\|nikR\|sp\|P0A6Z6\|NIKR_ECOLI | 82.576 | 132 | 23 | 0 | 1 | 132 | 1 | 132 | 1.34e-68 | 199 | 89 | BAC0275\|nikR\|sp\|P0A6Z6\|NIKR_ECOLI |
| 17956_chromosome | oqxA | *Phytobacter diazotrophicus* | Pd-PT5 | | MJBCEP_05552 | BAC0294\|oqxA\|tr\|Q69HW3\|Q69HW3_ECOL | 90.537 | 391 | 37 | 0 | 1 | 391 | 1 | 391 | 0 | 683 | 100 | BAC0294\|oqxA\|tr\|Q69HW3\|Q69HW3_ECOLX |
| 17956_chromosome | oqxB | *Phytobacter diazotrophicus* | Pd-PT5 | | MJBCEP_05553 | BAC0295\|oqxB\|tr\|Q69HW2\|Q69HW2_ECOL | 96.857 | 1050 | 33 | 0 | 1 | 1050 | 1 | 1050 | 0 | 2055 | 100 | BAC0295\|oqxB\|tr\|Q69HW2\|Q69HW2_ECOLX |
| 17956_chromosome | ostA/lptD | *Phytobacter diazotrophicus* | Pd-PT5 | | MJBCEP_01167 | BAC0296\|ostA/lptD\|sp\|P31554\|LPTD_ECOLI | 81.783 | 785 | 138 | 4 | 9 | 789 | 1 | 784 | 0 | 1358 | 99 | BAC0296\|ostA/lptD\|sp\|P31554\|LPTD_ECOLI |
| 17956_chromosome | oxyRkp | *Phytobacter diazotrophicus* | Pd-PT5 | | MJBCEP_01802 | BAC0536\|oxyRkp\|tr\|C4WZN6\|C4WZN6_KLE | 97.705 | 305 | 7 | 0 | 1 | 305 | 1 | 305 | 0 | 611 | 100 | BAC0536\|oxyRkp\|tr\|C4WZN6\|C4WZN6_KLEP |
| 17956_chromosome | phoB | *Phytobacter diazotrophicus* | Pd-PT5 | | MJBCEP_04244 | BAC0530\|phoB\|tr\|C4X6T6\|C4X6T6_KLEPN | 90.991 | 222 | 20 | 0 | 1 | 222 | 15 | 236 | 3,26E-136 | 417 | 99 | BAC0530\|phoB\|tr\|C4X6T6\|C4X6T6_KLEPN |
| 17956_chromosome | phoR | *Phytobacter diazotrophicus* | Pd-PT5 | | MJBCEP_04243 | BAC0531\|phoR\|tr\|C4X6T5\|C4X6T5_KLEPN | 81.59 | 478 | 87 | 1 | 1 | 477 | 5 | 482 | 0 | 827 | 99 | BAC0531\|phoR\|tr\|C4X6T5\|C4X6T5_KLEPN |
| 17956_chromosome | pitA | *Phytobacter diazotrophicus* | Pd-PT5 | | MJBCEP_02253 | BAC0312\|pitA\|sp\|P0AFJ7\|PITA_ECOLI | 86.172 | 499 | 68 | 1 | 1 | 498 | 1 | 499 | 0 | 848 | 100 | BAC0312\|pitA\|sp\|P0AFJ7\|PITA_ECOLI |
| 17956_chromosome | pstA | *Phytobacter diazotrophicus* | Pd-PT5 | | MJBCEP_01968 | BAC0315\|pstA\|sp\|P07654\|PSTA_ECOLI | 91.525 | 295 | 25 | 0 | 1 | 295 | 1 | 295 | 0 | 544 | 100 | BAC0315\|pstA\|sp\|P07654\|PSTA_ECOLI |
| 17956_chromosome | pstB | *Phytobacter diazotrophicus* | Pd-PT5 | | MJBCEP_01969 | BAC0316\|pstB\|sp\|P0AAH0\|PSTB_ECOLI | 97.276 | 257 | 7 | 0 | 1 | 257 | 1 | 257 | 0 | 526 | 100 | BAC0316\|pstB\|sp\|P0AAH0\|PSTB_ECOLI |
| 17956_chromosome | pstC | *Phytobacter diazotrophicus* | Pd-PT5 | | MJBCEP_01967 | BAC0317\|pstC\|sp\|P0AGH8\|PSTC_ECOLI | 94.984 | 319 | 16 | 0 | 1 | 319 | 1 | 319 | 0 | 594 | 100 | BAC0317\|pstC\|sp\|P0AGH8\|PSTC_ECOLI |
| 17956_chromosome | pstS | *Phytobacter diazotrophicus* | Pd-PT5 | | MJBCEP_01966 | BAC0318\|pstS\|sp\|P0AG82\|PSTS_ECOLI | 87.861 | 346 | 42 | 0 | 1 | 346 | 1 | 346 | 0 | 602 | 100 | BAC0318\|pstS\|sp\|P0AG82\|PSTS_ECOLI |
| 17956_chromosome | rcnR/yohL | *Phytobacter diazotrophicus* | Pd-PT5 | | MJBCEP_03421 | BAC0332\|rcnR/yohL\|sp\|P64530\|RCNR_ECO | 87.778 | 90 | 11 | 0 | 1 | 90 | 1 | 90 | 2,23E-39 | 161 | 100 | BAC0332\|rcnR/yohL\|sp\|P64530\|RCNR_ECOL |
| 17956_chromosome | robA | *Phytobacter diazotrophicus* | Pd-PT5 | | MJBCEP_01235 | BAC0334\|robA\|sp\|P0ACI0\|ROB_ECOLI | 81.661 | 289 | 53 | 0 | 1 | 289 | 1 | 289 | 0 | 496 | 100 | BAC0334\|robA\|sp\|P0ACI0\|ROB_ECOLI |
| 17956_chromosome | rpoS | *Phytobacter diazotrophicus* | Pd-PT5 | | MJBCEP_03170 | BAC0335\|rpoS\|sp\|P35540\|RPOS_SHIFL | 98.788 | 330 | 4 | 0 | 1 | 330 | 1 | 330 | 0 | 652 | 100 | BAC0335\|rpoS\|sp\|P35540\|RPOS_SHIFL |
| 17956_chromosome | smdA | *Phytobacter diazotrophicus* | Pd-PT5 | | MJBCEP_00765 | BAC0353\|smdA\|tr\|A7VN01\|A7VN01_SERMA | 81.261 | 587 | 110 | 0 | 1 | 587 | 1 | 587 | 0 | 951 | 100 | BAC0353\|smdA\|tr\|A7VN01\|A7VN01_SERMA |
| 17956_chromosome | sodA | *Phytobacter diazotrophicus* | Pd-PT5 | | MJBCEP_01863 | BAC0368\|sodA\|sp\|P00448\|SODM_ECOLI | 97.087 | 206 | 6 | 0 | 1 | 206 | 1 | 206 | 1,32E-136 | 417 | 100 | BAC0368\|sodA\|sp\|P00448\|SODM_ECOLI |
| 17956_chromosome | sodB | *Phytobacter diazotrophicus* | Pd-PT5 | | MJBCEP_04473 | BAC0707\|sodB\|sp\|P0AGD3\|SODF_ECOLI | 90.674 | 193 | 18 | 0 | 1 | 193 | 1 | 193 | 2,05E-117 | 367 | 100 | BAC0707\|sodB\|sp\|P0AGD3\|SODF_ECOLI |
| 17956_chromosome | soxR | *Phytobacter diazotrophicus* | Pd-PT5 | | MJBCEP_01569 | BAC0370\|soxR\|sp\|P0ACS2\|SOXR_ECOLI | 88.816 | 152 | 17 | 0 | 1 | 152 | 1 | 152 | 7,89E-86 | 281 | 100 | BAC0370\|soxR\|sp\|P0ACS2\|SOXR_ECOLI |
| 17956_chromosome | soxS | *Phytobacter diazotrophicus* | Pd-PT5 | | MJBCEP_01570 | BAC0371\|soxS\|sp\|P0A9E2\|SOXS_ECOLI | 89.524 | 105 | 11 | 0 | 1 | 105 | 1 | 105 | 8.29e-69 | 197 | 98 | BAC0371\|soxS\|sp\|P0A9E2\|SOXS_ECOLI |
| 17956_chromosome | sugE | *Phytobacter diazotrophicus* | Pd-PT5 | | MJBCEP_01508 | BAC0378\|sugE\|sp\|P69937\|SUGE_ECOLI | 87.5 | 104 | 13 | 0 | 1 | 104 | 1 | 104 | 1.06e-59 | 174 | 99 | BAC0378\|sugE\|sp\|P69937\|SUGE_ECOLI |
| 17956_chromosome | tolC | *Phytobacter diazotrophicus* | Pd-PT5 | | MJBCEP_02782 | BAC0393\|tolC\|sp\|P02930\|TOLC_ECOLI | 86.57 | 484 | 61 | 2 | 1 | 480 | 1 | 484 | 0 | 825 | 99 | BAC0393\|tolC\|sp\|P02930\|TOLC_ECOLI |
| 17956_chromosome | ychH | *Phytobacter diazotrophicus* | Pd-PT5 | | MJBCEP_05346 | BAC0434\|ychH\|sp\|P0AB49\|YCHH_ECOLI | 86.957 | 92 | 11 | 1 | 1 | 91 | 1 | 92 | 1,89E-30 | 139 | 100 | BAC0434\|ychH\|sp\|P0AB49\|YCHH_ECOLI |
| 17956_chromosome | yieF | *Phytobacter diazotrophicus* | Pd-PT5 | | MJBCEP_01977 | BAC0541\|yieF\|sp\|P0AGE6\|YIEF_ECOLI | 86.631 | 187 | 25 | 0 | 1 | 187 | 1 | 187 | 2.62e-122 | 338 | 99 | BAC0541\|yieF\|sp\|P0AGE6\|YIEF_ECOLI |
| 17956_chromosome | zntR/yhdM | *Phytobacter diazotrophicus* | Pd-PT5 | | MJBCEP_02470 | BAC0462\|zntR/yhdM\|sp\|P0ACS5\|ZNTR_ECO | 86.429 | 140 | 19 | 0 | 1 | 140 | 1 | 140 | 4,23E-75 | 256 | 99 | BAC0462\|zntR/yhdM\|sp\|P0ACS5\|ZNTR_ECO |
| 17956_chromosome | znuB/yebI | *Phytobacter diazotrophicus* | Pd-PT5 | | MJBCEP_05716 | BAC0464\|znuB/yebI\|sp\|P39832\|ZNUB_ECOL | 93.103 | 261 | 18 | 0 | 1 | 261 | 1 | 261 | 5,59E-160 | 478 | 100 | BAC0464\|znuB/yebI\|sp\|P39832\|ZNUB_ECOLI |
| 17956_chromosome | znuC/yebM | *Phytobacter diazotrophicus* | Pd-PT5 | | MJBCEP_05715 | BAC0465\|znuC/yebM\|sp\|P0A9X1\|ZNUC_EC | 88.4 | 250 | 29 | 0 | 1 | 250 | 1 | 250 | 5,21E-150 | 452 | 99 | BAC0465\|znuC/yebM\|sp\|P0A9X1\|ZNUC_ECO |
| 17956_chromosome | zraR/hydH | *Phytobacter diazotrophicus* | Pd-PT5 | | MJBCEP_01643 | BAC0467\|zraR/hydH\|sp\|P14375\|ZRAR_ECO | 83.521 | 443 | 71 | 1 | 1 | 443 | 1 | 441 | 0 | 746 | 100 | BAC0467\|zraR/hydH\|sp\|P14375\|ZRAR_ECOL |
| 17956_chromosome | zupT/ygiE | *Phytobacter diazotrophicus* | Pd-PT5 | | MJBCEP_02778 | BAC0469\|zupT/ygiE\|sp\|P0A8H3\|ZUPT_ECO | 88.803 | 259 | 27 | 1 | 1 | 259 | 1 | 257 | 9,00E-142 | 431 | 100 | BAC0469\|zupT/ygiE\|sp\|P0A8H3\|ZUPT_ECOL |
| 17956_chromosome | zur/yjbK | *Phytobacter diazotrophicus* | Pd-PT5 | | MJBCEP_01589 | BAC0470\|zur/yjbK\|sp\|P0AC51\|ZUR_ECOLI | 88.304 | 171 | 20 | 0 | 1 | 171 | 1 | 171 | 2.17e-114 | 317 | 100 | BAC0470\|zur/yjbK\|sp\|P0AC51\|ZUR_ECOLI |
| 17956_plasmid_2 | arsB | *Phytobacter diazotrophicus* | Pd-PT5 | 2 | LAIOGG_0026 | BAC0578\|arsB\|tr\|O50594\|O50594_ACIMU | 87.383 | 428 | 54 | 0 | 1 | 428 | 1 | 428 | 0 | 726 | 99 | BAC0578\|arsB\|tr\|O50594\|O50594_ACIMU |
| 17956_plasmid_2 | arsC | *Phytobacter diazotrophicus* | Pd-PT5 | 2 | LAIOGG_0025 | BAC0582\|arsC\|sp\|P08692\|ARSC1_ECOLX | 83.571 | 140 | 23 | 0 | 1 | 140 | 1 | 140 | 2.59e-88 | 249 | 99 | BAC0582\|arsC\|sp\|P08692\|ARSC1_ECOLX |
| 17956_plasmid_2 | chrA | *Phytobacter diazotrophicus* | Pd-PT5 | 2 | LAIOGG_0047 | tr\|A0ABN6LZT4\|A0ABN6LZT4_9ENTR | 100 | 459 | 0 | 0 | 1 | 459 | 1 | 459 | 0 | 901 | 100 | tr\|A0ABN6LZT4\|A0ABN6LZT4_9ENTR |
| 17956_plasmid_2 | chrB | *Phytobacter diazotrophicus* | Pd-PT5 | 2 | LAIOGG_0048 | tr\|A0ABN6LZX9\|A0ABN6LZX9_9ENTR | 100 | 325 | 0 | 0 | 1 | 325 | 1 | 325 | 0 | 665 | 100 | tr\|A0ABN6LZX9\|A0ABN6LZX9_9ENTR |
| 17956_plasmid_2 | ncrA | *Phytobacter diazotrophicus* | Pd-PT5 | 2 | LAIOGG_0052 | BAC0263\|ncrA\|tr\|Q06VT3\|Q06VT3_9BACT | 100 | 432 | 0 | 0 | 1 | 432 | 1 | 432 | 0 | 865 | 100 | BAC0263\|ncrA\|tr\|Q06VT3\|Q06VT3_9BACT |
| 17956_plasmid_2 | ncrB | *Phytobacter diazotrophicus* | Pd-PT5 | 2 | LAIOGG_0053 | BAC0264\|ncrB\|tr\|Q06VT2\|Q06VT2_9BACT | 100 | 89 | 0 | 0 | 1 | 89 | 1 | 89 | 1.15e-61 | 177 | 100 | BAC0264\|ncrB\|tr\|Q06VT2\|Q06VT2_9BACT |
| 17956_plasmid_2 | ncrC | *Phytobacter diazotrophicus* | Pd-PT5 | 2 | LAIOGG_0054 | BAC0265\|ncrC\|tr\|D5CKG5\|D5CKG5_ENTCC | 100 | 376 | 0 | 0 | 1 | 376 | 1 | 376 | 0 | 768 | 100 | BAC0265\|ncrC\|tr\|D5CKG5\|D5CKG5_ENTCC |
| 17956_plasmid_2 | ncrY | *Phytobacter diazotrophicus* | Pd-PT5 | 2 | LAIOGG_0055 | BAC0266\|ncrY\|tr\|Q06VT0\|Q06VT0_9BACT | 100 | 136 | 0 | 0 | 1 | 136 | 5 | 140 | 1,67E-85 | 282 | 100 | BAC0266\|ncrY\|tr\|Q06VT0\|Q06VT0_9BACT |
| 17956_plasmid_2 | pcoA | *Phytobacter diazotrophicus* | Pd-PT5 | 2 | LAIOGG_0107 | BAC0303\|pcoA\|sp\|Q47452\|PCOA_ECOLX | 100 | 605 | 0 | 0 | 1 | 605 | 1 | 605 | 0 | 1255 | 100 | BAC0303\|pcoA\|sp\|Q47452\|PCOA_ECOLX |
| 17956_plasmid_2 | pcoB | *Phytobacter diazotrophicus* | Pd-PT5 | 2 | LAIOGG_0108 | BAC0304\|pcoB\|sp\|Q47453\|PCOB_ECOLX | 99.662 | 296 | 1 | 0 | 3 | 298 | 1 | 296 | 0 | 608 | 99 | BAC0304\|pcoB\|sp\|Q47453\|PCOB_ECOLX |
| 17956_plasmid_2 | pcoC | *Phytobacter diazotrophicus* | Pd-PT5 | 2 | LAIOGG_0109 | BAC0305\|pcoC\|sp\|Q47454\|PCOC_ECOLX | 100 | 126 | 0 | 0 | 1 | 126 | 1 | 126 | 1,04E-75 | 256 | 100 | BAC0305\|pcoC\|sp\|Q47454\|PCOC_ECOLX |
| 17956_plasmid_2 | pcoD | *Phytobacter diazotrophicus* | Pd-PT5 | 2 | LAIOGG_0110 | BAC0306\|pcoD\|sp\|Q47455\|PCOD_ECOLX | 99.353 | 309 | 2 | 0 | 1 | 309 | 1 | 309 | 0 | 609 | 100 | BAC0306\|pcoD\|sp\|Q47455\|PCOD_ECOLX |
| 17956_plasmid_2 | pcoE | *Phytobacter diazotrophicus* | Pd-PT5 | 2 | LAIOGG_0113 | BAC0307\|pcoE\|sp\|Q47459\|PCOE_ECOLX | 90.972 | 144 | 13 | 0 | 1 | 144 | 1 | 144 | 1.94e-83 | 237 | 100 | BAC0307\|pcoE\|sp\|Q47459\|PCOE_ECOLX |
| 17956_plasmid_2 | pcoR | *Phytobacter diazotrophicus* | Pd-PT5 | 2 | LAIOGG_0111 | BAC0308\|pcoR\|sp\|Q47456\|PCOR_ECOLX | 100 | 226 | 0 | 0 | 1 | 226 | 1 | 226 | 6,75E-153 | 457 | 100 | BAC0308\|pcoR\|sp\|Q47456\|PCOR_ECOLX |
| 17956_plasmid_2 | pcoS | *Phytobacter diazotrophicus* | Pd-PT5 | 2 | LAIOGG_0112 | BAC0309\|pcoS\|sp\|Q47457\|PCOS_ECOLX | 98.712 | 466 | 6 | 0 | 1 | 466 | 1 | 466 | 0 | 945 | 100 | BAC0309\|pcoS\|sp\|Q47457\|PCOS_ECOLX |
| 17956_plasmid_2 | silA | *Phytobacter diazotrophicus* | Pd-PT5 | 2 | LAIOGG_0100 | BAC0341\|silA\|sp\|Q9ZHC9\|SILA_SALTM | 99.237 | 1048 | 8 | 0 | 1 | 1048 | 1 | 1048 | 0 | 2105 | 100 | BAC0341\|silA\|sp\|Q9ZHC9\|SILA_SALTM |
| 17956_plasmid_2 | silB | *Phytobacter diazotrophicus* | Pd-PT5 | 2 | LAIOGG_0099 | BAC0342\|silB\|sp\|Q9ZHD0\|SILB_SALTM | 96.047 | 430 | 17 | 0 | 1 | 430 | 1 | 430 | 0 | 857 | 100 | BAC0342\|silB\|sp\|Q9ZHD0\|SILB_SALTM |
| 17956_plasmid_2 | silC | *Phytobacter diazotrophicus* | Pd-PT5 | 2 | LAIOGG_0097 | BAC0343\|silC\|sp\|Q9ZHD2\|SILC_SALTM | 96.746 | 461 | 15 | 0 | 1 | 461 | 1 | 461 | 0 | 908 | 100 | BAC0343\|silC\|sp\|Q9ZHD2\|SILC_SALTM |
| 17956_plasmid_2 | silE | *Phytobacter diazotrophicus* | Pd-PT5 | 2 | LAIOGG_0094 | BAC0344\|silE\|sp\|Q9Z4N3\|SILE_SALTM | 86.014 | 143 | 20 | 0 | 1 | 143 | 1 | 143 | 3,92E-72 | 248 | 100 | BAC0344\|silE\|sp\|Q9Z4N3\|SILE_SALTM |
| 17956_plasmid_2 | silF | *Phytobacter diazotrophicus* | Pd-PT5 | 2 | LAIOGG_0098 | tr\|R4WBT7\|R4WBT7_KLEPN | 97.436 | 117 | 3 | 0 | 1 | 117 | 1 | 117 | 1.37e-82 | 232 | 100 | tr\|R4WBT7\|R4WBT7_KLEPN |
| 17956_plasmid_2 | silP | *Phytobacter diazotrophicus* | Pd-PT5 | 2 | LAIOGG_0102 | BAC0346\|silP\|sp\|Q9ZHC7\|SILP_SALTM | 98.28 | 814 | 13 | 1 | 1 | 813 | 11 | 824 | 0 | 1627 | 100 | BAC0346\|silP\|sp\|Q9ZHC7\|SILP_SALTM |
| 17956_plasmid_2 | silR | *Phytobacter diazotrophicus* | Pd-PT5 | 2 | LAIOGG_0096 | BAC0347\|silR\|sp\|Q9ZHD3\|SILR_SALTM | 92.982 | 228 | 14 | 2 | 1 | 226 | 1 | 228 | 1,07E-136 | 419 | 100 | BAC0347\|silR\|sp\|Q9ZHD3\|SILR_SALTM |
| 17956_plasmid_2 | silS | *Phytobacter diazotrophicus* | Pd-PT5 | 2 | LAIOGG_0095 | BAC0348\|silS\|sp\|Q9ZHD4\|SILS_SALTM | 91.498 | 494 | 38 | 3 | 1 | 490 | 1 | 494 | 0 | 907 | 99 | BAC0348\|silS\|sp\|Q9ZHD4\|SILS_SALTM |
| 17956_plasmid_novel_85786f | merA | *Phytobacter diazotrophicus* | Pd-PT5 | 34 | OLNOMF_020 | sp\|Q51772\|MERA_PSEFL | 99.635 | 548 | 2 | 0 | 1 | 548 | 1 | 548 | 0 | 1105 | 100 | sp\|Q51772\|MERA_PSEFL |
| 17956_plasmid_novel_85786f | merD | *Phytobacter diazotrophicus* | Pd-PT5 | 34 | OLNOMF_021 | BAC0666\|merD\|tr\|O66018\|O66018_PSEST | 97.521 | 121 | 3 | 0 | 1 | 121 | 1 | 121 | 5.77e-82 | 231 | 100 | BAC0666\|merD\|tr\|O66018\|O66018_PSEST |
| 17956_plasmid_novel_85786f | merF | *Phytobacter diazotrophicus* | Pd-PT5 | 34 | OLNOMF_019 | BAC0228\|merF\|tr\|Q2QCN0\|Q2QCN0_9PSED | 100 | 81 | 0 | 0 | 1 | 81 | 1 | 81 | 8,24E-40 | 159 | 100 | BAC0228\|merF\|tr\|Q2QCN0\|Q2QCN0_9PSED |
| 17956_plasmid_novel_85786f | merP | *Phytobacter diazotrophicus* | Pd-PT5 | 34 | OLNOMF_018 | sp\|Q51770\|MERP_PSEFL | 100 | 91 | 0 | 0 | 1 | 91 | 1 | 91 | 4.01e-62 | 179 | 100 | sp\|Q51770\|MERP_PSEFL |
| 17956_plasmid_novel_85786f | merR2 | *Phytobacter diazotrophicus* | Pd-PT5 | 34 | OLNOMF_016 | BAC0688\|merR2\|tr\|Q79B70\|Q79B70_PSEST | 94.161 | 137 | 8 | 0 | 1 | 137 | 1 | 137 | 5,64E-81 | 268 | 96 | BAC0688\|merR2\|tr\|Q79B70\|Q79B70_PSEST |
| 17956_plasmid_novel_85786f | merT | *Phytobacter diazotrophicus* | Pd-PT5 | 34 | OLNOMF_017 | sp\|Q51769\|MERT_PSEFL | 99.138 | 116 | 1 | 0 | 1 | 116 | 1 | 116 | 4,95E-63 | 223 | 100 | sp\|Q51769\|MERT_PSEFL |
| 1818.2_chromosome | acrA | *Phytobacter ursingii* | Pu-PT4i | | FHJMIP_04669 | BAC0005\|acrA\|sp\|P0AE06\|ACRA_ECOLI | 84.962 | 399 | 58 | 1 | 1 | 399 | 1 | 397 | 0 | 650 | 100 | BAC0005\|acrA\|sp\|P0AE06\|ACRA_ECOLI |
| 1818.2_chromosome | acrB | *Phytobacter ursingii* | Pu-PT4i | | FHJMIP_04670 | BAC0006\|acrB\|sp\|P31224\|ACRB_ECOLI | 89.418 | 1049 | 111 | 0 | 1 | 1049 | 1 | 1049 | 0 | 1913 | 100 | BAC0006\|acrB\|sp\|P31224\|ACRB_ECOLI |
| 1818.2_chromosome | acrD | *Phytobacter ursingii* | Pu-PT4i | | FHJMIP_01812 | BAC0563\|acrD\|tr\|Q8ZN77\|Q8ZN77_SALTY | 90.531 | 1035 | 98 | 0 | 1 | 1035 | 1 | 1035 | 0 | 1940 | 99 | BAC0563\|acrD\|tr\|Q8ZN77\|Q8ZN77_SALTY |
| 1818.2_chromosome | actP/yjcG | *Phytobacter ursingii* | Pu-PT4i | | FHJMIP_05461 | BAC0564\|actP/yjcG\|sp\|P32705\|ACTP_ECOL | 91.075 | 549 | 49 | 0 | 1 | 549 | 1 | 549 | 0 | 1011 | 100 | BAC0564\|actP/yjcG\|sp\|P32705\|ACTP_ECOLI |
| 1818.2_chromosome | arsA | *Phytobacter ursingii* | Pu-PT4i | | FHJMIP_03096 | BAC0030\|arsA\|sp\|P52145\|ARSA2_ECOLX | 99.142 | 583 | 5 | 0 | 1 | 583 | 1 | 583 | 0 | 1181 | 100 | BAC0030\|arsA\|sp\|P52145\|ARSA2_ECOLX |
| 1818.2_chromosome | arsA | *Phytobacter ursingii* | Pu-PT4i | | FHJMIP_03462 | BAC0030\|arsA\|sp\|P52145\|ARSA2_ECOLX | 99.142 | 583 | 5 | 0 | 1 | 583 | 1 | 583 | 0 | 1181 | 100 | BAC0030\|arsA\|sp\|P52145\|ARSA2_ECOLX |
| 1818.2_chromosome | arsB | *Phytobacter ursingii* | Pu-PT4i | | FHJMIP_03097 | BAC0576\|arsB\|sp\|P52146\|ARSB2_ECOLX | 99.534 | 429 | 2 | 0 | 1 | 429 | 1 | 429 | 0 | 822 | 100 | BAC0576\|arsB\|sp\|P52146\|ARSB2_ECOLX |
| 1818.2_chromosome | arsB | *Phytobacter ursingii* | Pu-PT4i | | FHJMIP_03461 | BAC0576\|arsB\|sp\|P52146\|ARSB2_ECOLX | 99.534 | 429 | 2 | 0 | 1 | 429 | 1 | 429 | 0 | 822 | 100 | BAC0576\|arsB\|sp\|P52146\|ARSB2_ECOLX |
| 1818.2_chromosome | arsC | *Phytobacter ursingii* | Pu-PT4i | | FHJMIP_03098 | BAC0583\|arsC\|sp\|P52147\|ARSC2_ECOLX | 99.291 | 141 | 1 | 0 | 1 | 141 | 1 | 141 | 1.43e-102 | 285 | 100 | BAC0583\|arsC\|sp\|P52147\|ARSC2_ECOLX |

| | | | | | | | | | | | | | | | | | | |
|---|---|---|---|---|---|---|---|---|---|---|---|---|---|---|---|---|---|---|
| 1818.2_chromosome | arsC | *Phytobacter ursingii* | Pu-PT4i | | FHJMIP_03460 | BAC0583\|arsC\|sp\|P52147\|ARSC2_ECOLX | 98.582 | 141 | 2 | 0 | 1 | 141 | 1 | 141 | 6.49e-102 | 283 | 100 | BAC0583\|arsC\|sp\|P52147\|ARSC2_ECOLX |
| 1818.2_chromosome | arsD | *Phytobacter ursingii* | Pu-PT4i | | FHJMIP_03095 | BAC0587\|arsD\|sp\|P52148\|ARSD2_ECOLX | 98.333 | 120 | 2 | 0 | 1 | 120 | 1 | 120 | 1,76E-71 | 245 | 100 | BAC0587\|arsD\|sp\|P52148\|ARSD2_ECOLX |
| 1818.2_chromosome | arsD | *Phytobacter ursingii* | Pu-PT4i | | FHJMIP_03463 | BAC0587\|arsD\|sp\|P52148\|ARSD2_ECOLX | 98.333 | 120 | 2 | 0 | 1 | 120 | 1 | 120 | 1,76E-71 | 245 | 100 | BAC0587\|arsD\|sp\|P52148\|ARSD2_ECOLX |
| 1818.2_chromosome | arsR | *Phytobacter ursingii* | Pu-PT4i | | FHJMIP_03094 | BAC0591\|arsR\|sp\|P52144\|ARSR2_ECOLX | 100 | 117 | 0 | 0 | 1 | 117 | 1 | 117 | 2.09e-84 | 237 | 100 | BAC0591\|arsR\|sp\|P52144\|ARSR2_ECOLX |
| 1818.2_chromosome | arsR | *Phytobacter ursingii* | Pu-PT4i | | FHJMIP_03464 | BAC0591\|arsR\|sp\|P52144\|ARSR2_ECOLX | 100 | 117 | 0 | 0 | 1 | 117 | 1 | 117 | 2.09e-84 | 237 | 100 | BAC0591\|arsR\|sp\|P52144\|ARSR2_ECOLX |
| 1818.2_chromosome | baeR | *Phytobacter ursingii* | Pu-PT4i | | FHJMIP_02110 | BAC0039\|baeR\|sp\|P69228\|BAER_ECOLI | 93.333 | 240 | 16 | 0 | 1 | 240 | 1 | 240 | 1,82E-151 | 457 | 100 | BAC0039\|baeR\|sp\|P69228\|BAER_ECOLI |
| 1818.2_chromosome | bcr | *Phytobacter ursingii* | Pu-PT4i | | FHJMIP_02020 | BAC0041\|bcr\|sp\|P28246\|BCR_ECOLI | 86.364 | 396 | 54 | 0 | 1 | 396 | 1 | 396 | 0 | 663 | 99 | BAC0041\|bcr\|sp\|P28246\|BCR_ECOLI |
| 1818.2_chromosome | bhsA/ycfR/com | *Phytobacter ursingii* | Pu-PT4i | | FHJMIP_02532 | BAC0049\|bhsA/ycfR/comC\|sp\|P0AB40\|BHSA | 81.176 | 85 | 16 | 0 | 1 | 85 | 1 | 85 | 8.06e-48 | 142 | 100 | BAC0049\|bhsA/ycfR/comC\|sp\|P0AB40\|BHSA_ |
| 1818.2_chromosome | copA | *Phytobacter ursingii* | Pu-PT4i | | FHJMIP_04647 | BAC0725\|copA\|sp\|Q59385\|COPA_ECOLI | 84.892 | 834 | 125 | 1 | 1 | 833 | 1 | 834 | 0 | 1397 | 100 | BAC0725\|copA\|sp\|Q59385\|COPA_ECOLI |
| 1818.2_chromosome | corA | *Phytobacter ursingii* | Pu-PT4i | | FHJMIP_00702 | BAC0641\|corA\|sp\|P0A2R8\|CORA_SALTY | 95.253 | 316 | 15 | 0 | 1 | 316 | 1 | 316 | 0 | 616 | 100 | BAC0641\|corA\|sp\|P0A2R8\|CORA_SALTY |
| 1818.2_chromosome | corC | *Phytobacter ursingii* | Pu-PT4i | | FHJMIP_04339 | BAC0088\|corC\|sp\|P0A2L3\|CORC_SALTY | 94.178 | 292 | 16 | 1 | 1 | 291 | 1 | 292 | 0 | 529 | 100 | BAC0088\|corC\|sp\|P0A2L3\|CORC_SALTY |
| 1818.2_chromosome | corD | *Phytobacter ursingii* | Pu-PT4i | | FHJMIP_05099 | BAC0644\|corD\|sp\|Q56017\|APAG_SALTY | 85.6 | 125 | 18 | 0 | 1 | 125 | 1 | 125 | 1,25E-61 | 221 | 100 | BAC0644\|corD\|sp\|Q56017\|APAG_SALTY |
| 1818.2_chromosome | cpxA | *Phytobacter ursingii* | Pu-PT4i | | FHJMIP_00585 | BAC0532\|cpxA\|tr\|C4WZK5\|C4WZK5_KLEPN | 93.873 | 457 | 28 | 0 | 1 | 457 | 1 | 457 | 0 | 815 | 100 | BAC0532\|cpxA\|tr\|C4WZK5\|C4WZK5_KLEPN |
| 1818.2_chromosome | cpxR | *Phytobacter ursingii* | Pu-PT4i | | FHJMIP_00586 | BAC0533\|cpxR\|tr\|C4WZK6\|C4WZK6_KLEPN | 96.121 | 232 | 9 | 0 | 1 | 232 | 1 | 232 | 4.62e-155 | 425 | 100 | BAC0533\|cpxR\|tr\|C4WZK6\|C4WZK6_KLEPN |
| 1818.2_chromosome | cueR/ybbI | *Phytobacter ursingii* | Pu-PT4i | | FHJMIP_04646 | BAC0105\|cueR/ybbI\|sp\|P0A9G4\|CUER_ECO | 85.075 | 134 | 20 | 0 | 1 | 134 | 1 | 134 | 9,91E-72 | 244 | 96 | BAC0105\|cueR/ybbI\|sp\|P0A9G4\|CUER_ECOL |
| 1818.2_chromosome | cutE/lnt | *Phytobacter ursingii* | Pu-PT4i | | FHJMIP_04340 | BAC0115\|cutE/lnt\|sp\|P23930\|LNT_ECOLI | 83.953 | 511 | 82 | 0 | 1 | 511 | 1 | 511 | 0 | 886 | 99 | BAC0115\|cutE/lnt\|sp\|P23930\|LNT_ECOLI |
| 1818.2_chromosome | dsbA | *Phytobacter ursingii* | Pu-PT4i | | FHJMIP_00520 | BAC0136\|dsbA\|sp\|P0AEG4\|DSBA_ECOLI | 81.25 | 208 | 38 | 1 | 1 | 207 | 1 | 208 | 5.45e-131 | 362 | 100 | BAC0136\|dsbA\|sp\|P0AEG4\|DSBA_ECOLI |
| 1818.2_chromosome | dsbB | *Phytobacter ursingii* | Pu-PT4i | | FHJMIP_03646 | BAC0137\|dsbB\|sp\|P0A6M2\|DSBB_ECOLI | 81.818 | 176 | 32 | 0 | 1 | 176 | 1 | 176 | 2.84e-111 | 310 | 100 | BAC0137\|dsbB\|sp\|P0A6M2\|DSBB_ECOLI |
| 1818.2_chromosome | dsbC | *Phytobacter ursingii* | Pu-PT4i | | FHJMIP_01342 | BAC0138\|dsbC\|sp\|P0AEG6\|DSBC_ECOLI | 81.435 | 237 | 43 | 1 | 1 | 237 | 1 | 236 | 4,50E-134 | 413 | 100 | BAC0138\|dsbC\|sp\|P0AEG6\|DSBC_ECOLI |
| 1818.2_chromosome | emmdR | *Phytobacter ursingii* | Pu-PT4i | | FHJMIP_02335 | BAC0146\|emmdR\|tr\|D5CJ69\|D5CJ69_ENTC | 89.542 | 459 | 48 | 0 | 1 | 459 | 1 | 459 | 0 | 825 | 99 | BAC0146\|emmdR\|tr\|D5CJ69\|D5CJ69_ENTCC |
| 1818.2_chromosome | emrA | *Phytobacter ursingii* | Pu-PT4i | | FHJMIP_01567 | BAC0147\|emrA\|sp\|P27303\|EMRA_ECOLI | 83.077 | 390 | 66 | 0 | 1 | 390 | 1 | 390 | 0 | 660 | 100 | BAC0147\|emrA\|sp\|P27303\|EMRA_ECOLI |
| 1818.2_chromosome | emrB | *Phytobacter ursingii* | Pu-PT4i | | FHJMIP_01566 | BAC0148\|emrB\|sp\|P0AEJ0\|EMRB_ECOLI | 93.426 | 502 | 33 | 0 | 1 | 502 | 1 | 502 | 0 | 937 | 98 | BAC0148\|emrB\|sp\|P0AEJ0\|EMRB_ECOLI |
| 1818.2_chromosome | emrD | *Phytobacter ursingii* | Pu-PT4i | | FHJMIP_00031 | BAC0149\|emrD\|sp\|P31442\|EMRD_ECOLI | 82.234 | 394 | 69 | 1 | 1 | 394 | 1 | 393 | 0 | 569 | 95 | BAC0149\|emrD\|sp\|P31442\|EMRD_ECOLI |
| 1818.2_chromosome | emrR | *Phytobacter ursingii* | Pu-PT4i | | FHJMIP_01568 | BAC0559\|emrR\|sp\|P0ACR9\|MPRA_ECOLI | 90.857 | 175 | 16 | 0 | 1 | 175 | 1 | 175 | 4.55e-121 | 334 | 99 | BAC0559\|emrR\|sp\|P0ACR9\|MPRA_ECOLI |
| 1818.2_chromosome | fabI | *Phytobacter ursingii* | Pu-PT4i | | FHJMIP_03178 | BAC0156\|fabI\|sp\|P0AEK4\|FABI_ECOLI | 93.893 | 262 | 16 | 0 | 1 | 262 | 1 | 262 | 0 | 510 | 100 | BAC0156\|fabI\|sp\|P0AEK4\|FABI_ECOLI |
| 1818.2_chromosome | fieF/yiip | *Phytobacter ursingii* | Pu-PT4i | | FHJMIP_00588 | BAC0167\|fieF/yiip\|sp\|P69380\|FIEF_ECOLI | 87.671 | 292 | 36 | 0 | 1 | 292 | 1 | 292 | 0 | 516 | 99 | BAC0167\|fieF/yiip\|sp\|P69380\|FIEF_ECOLI |
| 1818.2_chromosome | glpF | *Phytobacter ursingii* | Pu-PT4i | | FHJMIP_00601 | BAC0181\|glpF\|sp\|P0AER0\|GLPF_ECOLI | 89.362 | 282 | 29 | 1 | 1 | 282 | 1 | 281 | 0 | 515 | 100 | BAC0181\|glpF\|sp\|P0AER0\|GLPF_ECOLI |
| 1818.2_chromosome | glpF | *Phytobacter ursingii* | Pu-PT4i | | FHJMIP_01199 | BAC0181\|glpF\|sp\|P0AER0\|GLPF_ECOLI | 92.308 | 78 | 6 | 0 | 1 | 78 | 1 | 78 | 2,22E-31 | 147 | 96 | BAC0181\|glpF\|sp\|P0AER0\|GLPF_ECOLI |
| 1818.2_chromosome | ibpA | *Phytobacter ursingii* | Pu-PT4i | | FHJMIP_00018 | BAC0194\|ibpA\|sp\|P0C054\|IBPA_ECOLI | 94.161 | 137 | 8 | 0 | 1 | 137 | 1 | 137 | 1.9e-95 | 266 | 100 | BAC0194\|ibpA\|sp\|P0C054\|IBPA_ECOLI |
| 1818.2_chromosome | ibpB | *Phytobacter ursingii* | Pu-PT4i | | FHJMIP_00019 | BAC0195\|ibpB\|sp\|P0C058\|IBPB_ECOLI | 80.986 | 142 | 27 | 0 | 1 | 142 | 1 | 142 | 5,01E-70 | 243 | 100 | BAC0195\|ibpB\|sp\|P0C058\|IBPB_ECOLI |
| 1818.2_chromosome | iclR | *Phytobacter ursingii* | Pu-PT4i | | FHJMIP_05538 | BAC0196\|iclR\|sp\|P16528\|ICLR_ECOLI | 87.226 | 274 | 35 | 0 | 1 | 274 | 1 | 274 | 0 | 495 | 99 | BAC0196\|iclR\|sp\|P16528\|ICLR_ECOLI |
| 1818.2_chromosome | kexD | *Phytobacter ursingii* | Pu-PT4i | | FHJMIP_02861 | BAC0492\|kexD\|tr\|A6TA71\|A6TA71_KLEP7 | 86.307 | 1037 | 142 | 0 | 1 | 1037 | 1 | 1037 | 0 | 1838 | 99 | BAC0492\|kexD\|tr\|A6TA71\|A6TA71_KLEP7 |
| 1818.2_chromosome | kpnE | *Phytobacter ursingii* | Pu-PT4i | | FHJMIP_02984 | BAC0476\|kpnE\|tr\|C4X7Z3\|C4X7Z3_KLEPN | 80 | 120 | 24 | 0 | 1 | 120 | 1 | 120 | 4.06e-64 | 186 | 100 | BAC0476\|kpnE\|tr\|C4X7Z3\|C4X7Z3_KLEPN |
| 1818.2_chromosome | kpnF | *Phytobacter ursingii* | Pu-PT4i | | FHJMIP_02985 | BAC0477\|kpnF\|tr\|C4X7Z4\|C4X7Z4_KLEPN | 82.569 | 109 | 19 | 0 | 1 | 109 | 1 | 109 | 3.55e-61 | 177 | 100 | BAC0477\|kpnF\|tr\|C4X7Z4\|C4X7Z4_KLEPN |
| 1818.2_chromosome | kpnO | *Phytobacter ursingii* | Pu-PT4i | | FHJMIP_02003 | BAC0529\|kpnO\|tr\|C4XBC3\|C4XBC3_KLEPN | 81.067 | 375 | 59 | 3 | 1 | 373 | 1 | 365 | 0 | 602 | 100 | BAC0529\|kpnO\|tr\|C4XBC3\|C4XBC3_KLEPN |
| 1818.2_chromosome | marA | *Phytobacter ursingii* | Pu-PT4i | | FHJMIP_03067 | BAC0560\|marA\|sp\|P0ACH5\|MARA_ECOLI | 92.126 | 127 | 10 | 0 | 1 | 127 | 1 | 127 | 2,63E-71 | 245 | 100 | BAC0560\|marA\|sp\|P0ACH5\|MARA_ECOLI |
| 1818.2_chromosome | marR | *Phytobacter ursingii* | Pu-PT4i | | FHJMIP_03068 | BAC0561\|marR\|sp\|P27245\|MARR_ECOLI | 87.5 | 144 | 18 | 0 | 11 | 154 | 1 | 144 | 5,68E-79 | 266 | 94 | BAC0561\|marR\|sp\|P27245\|MARR_ECOLI |
| 1818.2_chromosome | mdfA/cmr | *Phytobacter ursingii* | Pu-PT4i | | FHJMIP_04149 | BAC0208\|mdfA/cmr\|sp\|P0AEY8\|MDFA_ECO | 86.308 | 409 | 56 | 0 | 1 | 409 | 1 | 409 | 0 | 713 | 99 | BAC0208\|mdfA/cmr\|sp\|P0AEY8\|MDFA_ECOL |
| 1818.2_chromosome | mdtB/yegN | *Phytobacter ursingii* | Pu-PT4i | | FHJMIP_02114 | BAC0211\|mdtB/yegN\|sp\|P76398\|MDTB_ECO | 89.904 | 1040 | 105 | 0 | 1 | 1040 | 1 | 1040 | 0 | 1832 | 100 | BAC0211\|mdtB/yegN\|sp\|P76398\|MDTB_ECOL |
| 1818.2_chromosome | mdtC/yegO | *Phytobacter ursingii* | Pu-PT4i | | FHJMIP_02113 | BAC0212\|mdtC/yegO\|sp\|P76399\|MDTC_ECO | 89.951 | 1025 | 103 | 0 | 1 | 1025 | 1 | 1025 | 0 | 1828 | 100 | BAC0212\|mdtC/yegO\|sp\|P76399\|MDTC_ECO |
| 1818.2_chromosome | mdtG/yceE | *Phytobacter ursingii* | Pu-PT4i | | FHJMIP_02470 | BAC0215\|mdtG/yceE\|sp\|P25744\|MDTG_ECO | 84.328 | 402 | 60 | 1 | 2 | 403 | 5 | 403 | 0 | 660 | 98 | BAC0215\|mdtG/yceE\|sp\|P25744\|MDTG_ECO |
| 1818.2_chromosome | mdtK/ydhE | *Phytobacter ursingii* | Pu-PT4i | | FHJMIP_02763 | BAC0218\|mdtK/ydhE\|sp\|P37340\|MDTK_ECO | 88.84 | 457 | 51 | 0 | 1 | 457 | 1 | 457 | 0 | 810 | 100 | BAC0218\|mdtK/ydhE\|sp\|P37340\|MDTK_ECOL |
| 1818.2_chromosome | mgtA | *Phytobacter ursingii* | Pu-PT4i | | FHJMIP_05298 | BAC0087\|mgtA\|sp\|P0ABB8\|ATMA_ECOLI | 85.683 | 901 | 126 | 1 | 1 | 901 | 1 | 898 | 0 | 1607 | 100 | BAC0087\|mgtA\|sp\|P0ABB8\|ATMA_ECOLI |
| 1818.2_chromosome | mntH/yfeP | *Phytobacter ursingii* | Pu-PT4i | | FHJMIP_01855 | BAC0251\|mntH/yfeP\|sp\|P0A769\|MNTH_ECO | 89.563 | 412 | 43 | 0 | 1 | 412 | 1 | 412 | 0 | 728 | 100 | BAC0251\|mntH/yfeP\|sp\|P0A769\|MNTH_ECOL |
| 1818.2_chromosome | mntP/yebN | *Phytobacter ursingii* | Pu-PT4i | | FHJMIP_03746 | BAC0252\|mntP/yebN\|sp\|P76264\|MNTP_ECO | 84.409 | 186 | 29 | 0 | 1 | 186 | 1 | 186 | 3,61E-100 | 323 | 99 | BAC0252\|mntP/yebN\|sp\|P76264\|MNTP_ECO |
| 1818.2_chromosome | mntR | *Phytobacter ursingii* | Pu-PT4i | | FHJMIP_04195 | BAC0253\|mntR\|sp\|P0A9F1\|MNTR_ECOLI | 88.235 | 153 | 17 | 1 | 1 | 152 | 1 | 153 | 2.04e-93 | 263 | 97 | BAC0253\|mntR\|sp\|P0A9F1\|MNTR_ECOLI |
| 1818.2_chromosome | modA | *Phytobacter ursingii* | Pu-PT4i | | FHJMIP_04252 | BAC0609\|modA\|sp\|P37329\|MODA_ECOLI | 84.314 | 255 | 40 | 0 | 1 | 255 | 1 | 255 | 2,11E-145 | 443 | 99 | BAC0609\|modA\|sp\|P37329\|MODA_ECOLI |
| 1818.2_chromosome | modB | *Phytobacter ursingii* | Pu-PT4i | | FHJMIP_04251 | BAC0610\|modB\|sp\|P0AF01\|MODB_ECOLI | 92.576 | 229 | 17 | 0 | 1 | 229 | 1 | 229 | 1,09E-125 | 391 | 100 | BAC0610\|modB\|sp\|P0AF01\|MODB_ECOLI |
| 1818.2_chromosome | modC | *Phytobacter ursingii* | Pu-PT4i | | FHJMIP_04250 | BAC0611\|modC\|sp\|P09833\|MODC_ECOLI | 86.648 | 352 | 47 | 0 | 1 | 352 | 1 | 352 | 0 | 590 | 100 | BAC0611\|modC\|sp\|P09833\|MODC_ECOLI |
| 1818.2_chromosome | ncrA | *Phytobacter ursingii* | Pu-PT4i | | FHJMIP_01068 | BAC0698\|ncrA\|tr\|Q1KLR2\|Q1KLR2_SERMA | 82.407 | 432 | 76 | 0 | 1 | 432 | 1 | 432 | 0 | 718 | 100 | BAC0698\|ncrA\|tr\|Q1KLR2\|Q1KLR2_SERMA |
| 1818.2_chromosome | ncrC | *Phytobacter ursingii* | Pu-PT4i | | FHJMIP_01070 | BAC0265\|ncrC\|tr\|D5CKG5\|D5CKG5_ENTCC | 86.649 | 382 | 43 | 2 | 1 | 382 | 1 | 374 | 0 | 683 | 99 | BAC0265\|ncrC\|tr\|D5CKG5\|D5CKG5_ENTCC |
| 1818.2_chromosome | nfsA | *Phytobacter ursingii* | Pu-PT4i | | FHJMIP_04134 | BAC0540\|nfsA\|sp\|P17117\|NFSA_ECOLI | 82.083 | 240 | 43 | 0 | 1 | 240 | 1 | 240 | 1,55E-129 | 402 | 100 | BAC0540\|nfsA\|sp\|P17117\|NFSA_ECOLI |
| 1818.2_chromosome | nikA | *Phytobacter ursingii* | Pu-PT4i | | FHJMIP_00331 | BAC0270\|nikA\|sp\|P33590\|NIKA_ECOLI | 81.071 | 523 | 99 | 0 | 1 | 523 | 2 | 524 | 0 | 896 | 100 | BAC0270\|nikA\|sp\|P33590\|NIKA_ECOLI |
| 1818.2_chromosome | nikB | *Phytobacter ursingii* | Pu-PT4i | | FHJMIP_00330 | BAC0271\|nikB\|sp\|P33591\|NIKB_ECOLI | 83.758 | 314 | 51 | 0 | 1 | 314 | 1 | 314 | 0 | 548 | 100 | BAC0271\|nikB\|sp\|P33591\|NIKB_ECOLI |
| 1818.2_chromosome | nikC | *Phytobacter ursingii* | Pu-PT4i | | FHJMIP_00329 | BAC0272\|nikC\|sp\|P0AFA9\|NIKC_ECOLI | 84.477 | 277 | 43 | 0 | 1 | 277 | 1 | 277 | 2,11E-146 | 447 | 100 | BAC0272\|nikC\|sp\|P0AFA9\|NIKC_ECOLI |
| 1818.2_chromosome | nikR | *Phytobacter ursingii* | Pu-PT4i | | FHJMIP_00326 | BAC0275\|nikR\|sp\|P0A6Z6\|NIKR_ECOLI | 85.606 | 132 | 19 | 0 | 1 | 132 | 1 | 132 | 6.87e-72 | 207 | 89 | BAC0275\|nikR\|sp\|P0A6Z6\|NIKR_ECOLI |
| 1818.2_chromosome | nirB | *Phytobacter ursingii* | Pu-PT4i | | FHJMIP_01069 | BAC0277\|nirB\|tr\|Q6RUG2\|Q6RUG2_KLEOX | 85.393 | 89 | 13 | 0 | 1 | 89 | 1 | 89 | 6,43E-39 | 158 | 100 | BAC0277\|nirB\|tr\|Q6RUG2\|Q6RUG2_KLEOX |
| 1818.2_chromosome | ostA/lptD | *Phytobacter ursingii* | Pu-PT4i | | FHJMIP_05095 | BAC0296\|ostA/lptD\|sp\|P31554\|LPTD_ECOLI | 82.015 | 784 | 137 | 3 | 9 | 788 | 1 | 784 | 0 | 1363 | 99 | BAC0296\|ostA/lptD\|sp\|P31554\|LPTD_ECOLI |
| 1818.2_chromosome | oxyRkp | *Phytobacter ursingii* | Pu-PT4i | | FHJMIP_00632 | BAC0536\|oxyRkp\|tr\|C4WZN6\|C4WZN6_KLE | 97.705 | 305 | 7 | 0 | 1 | 305 | 1 | 305 | 0 | 611 | 100 | BAC0536\|oxyRkp\|tr\|C4WZN6\|C4WZN6_KLEP |
| 1818.2_chromosome | phoB | *Phytobacter ursingii* | Pu-PT4i | | FHJMIP_02607 | BAC0530\|phoB\|tr\|C4X6T6\|C4X6T6_KLEPN | 90.541 | 222 | 21 | 0 | 1 | 222 | 15 | 236 | 3,08E-135 | 415 | 99 | BAC0530\|phoB\|tr\|C4X6T6\|C4X6T6_KLEPN |
| 1818.2_chromosome | phoR | *Phytobacter ursingii* | Pu-PT4i | | FHJMIP_02606 | BAC0531\|phoR\|tr\|C4X6T5\|C4X6T5_KLEPN | 81.172 | 478 | 89 | 1 | 1 | 477 | 5 | 482 | 0 | 823 | 99 | BAC0531\|phoR\|tr\|C4X6T5\|C4X6T5_KLEPN |
| 1818.2_chromosome | pitA | *Phytobacter ursingii* | Pu-PT4i | | FHJMIP_00297 | BAC0312\|pitA\|sp\|P0AFJ7\|PITA_ECOLI | 85.772 | 499 | 70 | 1 | 1 | 498 | 1 | 499 | 0 | 848 | 100 | BAC0312\|pitA\|sp\|P0AFJ7\|PITA_ECOLI |
| 1818.2_chromosome | pstA | *Phytobacter ursingii* | Pu-PT4i | | FHJMIP_05582 | BAC0315\|pstA\|sp\|P07654\|PSTA_ECOLI | 91.186 | 295 | 26 | 0 | 1 | 295 | 1 | 295 | 0 | 541 | 100 | BAC0315\|pstA\|sp\|P07654\|PSTA_ECOLI |
| 1818.2_chromosome | pstB | *Phytobacter ursingii* | Pu-PT4i | | FHJMIP_05583 | BAC0316\|pstB\|sp\|P0AAH0\|PSTB_ECOLI | 97.276 | 257 | 7 | 0 | 1 | 257 | 1 | 257 | 0 | 526 | 100 | BAC0316\|pstB\|sp\|P0AAH0\|PSTB_ECOLI |
| 1818.2_chromosome | pstC | *Phytobacter ursingii* | Pu-PT4i | | FHJMIP_05581 | BAC0317\|pstC\|sp\|P0AGH8\|PSTC_ECOLI | 94.671 | 319 | 17 | 0 | 1 | 319 | 1 | 319 | 0 | 593 | 100 | BAC0317\|pstC\|sp\|P0AGH8\|PSTC_ECOLI |
| 1818.2_chromosome | pstS | *Phytobacter ursingii* | Pu-PT4i | | FHJMIP_05580 | BAC0318\|pstS\|sp\|P0AG82\|PSTS_ECOLI | 87.861 | 346 | 42 | 0 | 1 | 346 | 1 | 346 | 0 | 602 | 100 | BAC0318\|pstS\|sp\|P0AG82\|PSTS_ECOLI |
| 1818.2_chromosome | rcnR/yohL | *Phytobacter ursingii* | Pu-PT4i | | FHJMIP_01698 | BAC0332\|rcnR/yohL\|sp\|P64530\|RCNR_ECO | 87.778 | 90 | 11 | 0 | 1 | 90 | 1 | 90 | 2,35E-39 | 161 | 100 | BAC0332\|rcnR/yohL\|sp\|P64530\|RCNR_ECOL |
| 1818.2_chromosome | robA | *Phytobacter ursingii* | Pu-PT4i | | FHJMIP_05158 | BAC0334\|robA\|sp\|P0ACI0\|ROB_ECOLI | 82.007 | 289 | 52 | 0 | 1 | 289 | 1 | 289 | 0 | 498 | 100 | BAC0334\|robA\|sp\|P0ACI0\|ROB_ECOLI |
| 1818.2_chromosome | rpoS | *Phytobacter ursingii* | Pu-PT4i | | FHJMIP_01483 | BAC0335\|rpoS\|sp\|P35540\|RPOS_SHIFL | 98.788 | 330 | 4 | 0 | 1 | 330 | 1 | 330 | 0 | 652 | 100 | BAC0335\|rpoS\|sp\|P35540\|RPOS_SHIFL |
| 1818.2_chromosome | smdA | *Phytobacter ursingii* | Pu-PT4i | | FHJMIP_04704 | BAC0353\|smdA\|tr\|A7VN01\|A7VN01_SERMA | 81.431 | 587 | 109 | 0 | 1 | 587 | 1 | 587 | 0 | 954 | 100 | BAC0353\|smdA\|tr\|A7VN01\|A7VN01_SERMA |
| 1818.2_chromosome | sodA | *Phytobacter ursingii* | Pu-PT4i | | FHJMIP_00581 | BAC0368\|sodA\|sp\|P00448\|SODM_ECOLI | 97.087 | 206 | 6 | 0 | 1 | 206 | 1 | 206 | 1,32E-136 | 417 | 100 | BAC0368\|sodA\|sp\|P00448\|SODM_ECOLI |
| 1818.2_chromosome | sodB | *Phytobacter ursingii* | Pu-PT4i | | FHJMIP_02775 | BAC0707\|sodB\|sp\|P0AGD3\|SODF_ECOLI | 90.674 | 193 | 18 | 0 | 1 | 193 | 1 | 193 | 4.61e-133 | 366 | 100 | BAC0707\|sodB\|sp\|P0AGD3\|SODF_ECOLI |
| 1818.2_chromosome | soxR | *Phytobacter ursingii* | Pu-PT4i | | FHJMIP_05470 | BAC0370\|soxR\|sp\|P0ACS2\|SOXR_ECOLI | 90.132 | 152 | 15 | 0 | 1 | 152 | 1 | 152 | 3.24e-102 | 285 | 100 | BAC0370\|soxR\|sp\|P0ACS2\|SOXR_ECOLI |
| 1818.2_chromosome | soxS | *Phytobacter ursingii* | Pu-PT4i | | FHJMIP_05471 | BAC0371\|soxS\|sp\|P0A9E2\|SOXS_ECOLI | 90.476 | 105 | 10 | 0 | 1 | 105 | 1 | 105 | 4.9e-69 | 197 | 98 | BAC0371\|soxS\|sp\|P0A9E2\|SOXS_ECOLI |
| 1818.2_chromosome | sugE | *Phytobacter ursingii* | Pu-PT4i | | FHJMIP_05413 | BAC0378\|sugE\|sp\|P69937\|SUGE_ECOLI | 87.5 | 104 | 13 | 0 | 1 | 104 | 1 | 104 | 2.53e-59 | 172 | 99 | BAC0378\|sugE\|sp\|P69937\|SUGE_ECOLI |
| 1818.2_chromosome | tolC | *Phytobacter ursingii* | Pu-PT4i | | FHJMIP_01117 | BAC0393\|tolC\|sp\|P02930\|TOLC_ECOLI | 86.57 | 484 | 61 | 2 | 1 | 480 | 1 | 484 | 0 | 822 | 99 | BAC0393\|tolC\|sp\|P02930\|TOLC_ECOLI |
| 1818.2_chromosome | ychH | *Phytobacter ursingii* | Pu-PT4i | | FHJMIP_03493 | BAC0434\|ychH\|sp\|P0AB49\|YCHH_ECOLI | 86.957 | 92 | 11 | 1 | 1 | 91 | 1 | 92 | 1,89E-30 | 139 | 100 | BAC0434\|ychH\|sp\|P0AB49\|YCHH_ECOLI |
| 1818.2_chromosome | yieF | *Phytobacter ursingii* | Pu-PT4i | | FHJMIP_05589 | BAC0541\|yieF\|sp\|P0AGE6\|YIEF_ECOLI | 83.422 | 187 | 31 | 0 | 1 | 187 | 1 | 187 | 8,88E-103 | 327 | 99 | BAC0541\|yieF\|sp\|P0AGE6\|YIEF_ECOLI |
| 1818.2_chromosome | zntR/yhdM | *Phytobacter ursingii* | Pu-PT4i | | FHJMIP_00785 | BAC0462\|zntR/yhdM\|sp\|P0ACS5\|ZNTR_ECO | 86.429 | 140 | 19 | 0 | 1 | 140 | 1 | 140 | 8.27e-91 | 255 | 99 | BAC0462\|zntR/yhdM\|sp\|P0ACS5\|ZNTR_ECO |
| 1818.2_chromosome | znuB/yebI | *Phytobacter ursingii* | Pu-PT4i | | FHJMIP_03790 | BAC0464\|znuB/yebI\|sp\|P39832\|ZNUB_ECOL | 92.337 | 261 | 20 | 0 | 1 | 261 | 1 | 261 | 7,69E-158 | 475 | 100 | BAC0464\|znuB/yebI\|sp\|P39832\|ZNUB_ECOLI |
| 1818.2_chromosome | znuC/yebM | *Phytobacter ursingii* | Pu-PT4i | | FHJMIP_03789 | BAC0465\|znuC/yebM\|sp\|P0A9X1\|ZNUC_EC | 88 | 250 | 30 | 0 | 1 | 250 | 1 | 250 | 6,78E-149 | 449 | 99 | BAC0465\|znuC/yebM\|sp\|P0A9X1\|ZNUC_ECO |
| 1818.2_chromosome | zraR/hydH | *Phytobacter ursingii* | Pu-PT4i | | FHJMIP_00508 | BAC0467\|zraR/hydH\|sp\|P14375\|ZRAR_ECO | 82.432 | 444 | 74 | 2 | 1 | 443 | 1 | 441 | 0 | 736 | 100 | BAC0467\|zraR/hydH\|sp\|P14375\|ZRAR_ECOL |
| 1818.2_chromosome | zupT/ygiE | *Phytobacter ursingii* | Pu-PT4i | | FHJMIP_01113 | BAC0469\|zupT/ygiE\|sp\|P0A8H3\|ZUPT_ECO | 88.803 | 259 | 27 | 1 | 1 | 259 | 1 | 257 | 1,59E-140 | 431 | 100 | BAC0469\|zupT/ygiE\|sp\|P0A8H3\|ZUPT_ECOL |
| 1818.2_chromosome | zur/yjbK | *Phytobacter ursingii* | Pu-PT4i | | FHJMIP_05488 | BAC0470\|zur/yjbK\|sp\|P0AC51\|ZUR_ECOLI | 88.304 | 171 | 20 | 0 | 1 | 171 | 1 | 171 | 1.9e-114 | 317 | 100 | BAC0470\|zur/yjbK\|sp\|P0AC51\|ZUR_ECOLI |
| 1818.2_plasmid_1 | arsB | *Phytobacter ursingii* | Pu-PT4i | 35 | HCGLCF_0075 | BAC0576\|arsB\|sp\|P52146\|ARSB2_ECOLX | 86.48 | 429 | 58 | 0 | 1 | 429 | 1 | 429 | 0 | 738 | 100 | BAC0576\|arsB\|sp\|P52146\|ARSB2_ECOLX |
| 1818.2_plasmid_1 | arsC | *Phytobacter ursingii* | Pu-PT4i | 35 | HCGLCF_0076 | sp\|P0AB96\|ARSC_ECOLI | 88.652 | 141 | 16 | 0 | 1 | 141 | 1 | 141 | 2.11e-94 | 264 | 100 | sp\|P0AB96\|ARSC_ECOLI |
| 1818.2_plasmid_1 | arsH | *Phytobacter ursingii* | Pu-PT4i | 35 | HCGLCF_0073 | BAC0034\|arsH\|tr\|E8PS81\|E8PS81_YERPE | 83.761 | 234 | 36 | 1 | 1 | 234 | 1 | 232 | 1,12E-132 | 409 | 100 | BAC0034\|arsH\|tr\|E8PS81\|E8PS81_YERPE |
| 1818.2_plasmid_1 | arsR | *Phytobacter ursingii* | Pu-PT4i | 35 | HCGLCF_0074 | BAC0588\|arsR\|tr\|P74986\|P74986_YEREN | 84.27 | 89 | 14 | 0 | 1 | 89 | 1 | 89 | 1,18E-39 | 164 | 84 | BAC0588\|arsR\|tr\|P74986\|P74986_YEREN |
| 1818.2_plasmid_1 | merA | *Phytobacter ursingii* | Pu-PT4i | 35 | HCGLCF_0134 | sp\|P94702\|MERA_ENTAG | 99.643 | 561 | 2 | 0 | 1 | 561 | 1 | 561 | 0 | 1133 | 100 | sp\|P94702\|MERA_ENTAG |
| 1818.2_plasmid_1 | merA | *Phytobacter ursingii* | Pu-PT4i | 35 | HCGLCF_0212 | sp\|P94702\|MERA_ENTAG | 99.643 | 561 | 2 | 0 | 1 | 561 | 1 | 561 | 0 | 1133 | 100 | sp\|P94702\|MERA_ENTAG |
| 1818.2_plasmid_1 | merC | *Phytobacter ursingii* | Pu-PT4i | 35 | HCGLCF_0135 | BAC0664\|merC\|tr\|O66048\|O66048_PSEST | 80.142 | 141 | 28 | 0 | 1 | 141 | 1 | 141 | 2,01E-63 | 226 | 100 | BAC0664\|merC\|tr\|O66048\|O66048_PSEST |

| | | | | | | | | | | | | | | | | | | |
|---|---|---|---|---|---|---|---|---|---|---|---|---|---|---|---|---|---|---|
| 1818.2_plasmid_1 | merC | *Phytobacter ursingii* | Pu-PT4i | 35 | HCGLCF_0213 | BAC0664\|merC\|tr\|O66048\|O66048_PSEST | 80.142 | 141 | 28 | 0 | 1 | 141 | 1 | 141 | 2,01E-63 | 226 | 100 | BAC0664\|merC\|tr\|O66048\|O66048_PSEST |
| 1818.2_plasmid_1 | merD | *Phytobacter ursingii* | Pu-PT4i | 35 | HCGLCF_0133 | sp\|P0A2Q7\|MERD_ENTAG | 100 | 121 | 0 | 0 | 1 | 121 | 1 | 121 | 1.72e-83 | 235 | 100 | sp\|P0A2Q7\|MERD_ENTAG |
| 1818.2_plasmid_1 | merD | *Phytobacter ursingii* | Pu-PT4i | 35 | HCGLCF_0211 | sp\|P0A2Q7\|MERD_ENTAG | 100 | 121 | 0 | 0 | 1 | 121 | 1 | 121 | 1.72e-83 | 235 | 100 | sp\|P0A2Q7\|MERD_ENTAG |
| 1818.2_plasmid_1 | merE | *Phytobacter ursingii* | Pu-PT4i | 35 | HCGLCF_0132 | BAC0672\|merE\|tr\|Q79BE4\|Q79BE4_PSEST | 96.154 | 78 | 3 | 0 | 1 | 78 | 1 | 78 | 2,00E-51 | 150 | 100 | BAC0672\|merE\|tr\|Q79BE4\|Q79BE4_PSEST |
| 1818.2_plasmid_1 | merE | *Phytobacter ursingii* | Pu-PT4i | 35 | HCGLCF_0210 | BAC0672\|merE\|tr\|Q79BE4\|Q79BE4_PSEST | 96.154 | 78 | 3 | 0 | 1 | 78 | 1 | 78 | 2,00E-51 | 150 | 100 | BAC0672\|merE\|tr\|Q79BE4\|Q79BE4_PSEST |
| 1818.2_plasmid_1 | merP | *Phytobacter ursingii* | Pu-PT4i | 35 | HCGLCF_0136 | sp\|P0A218\|MERP_ENTCL | 100 | 91 | 0 | 0 | 1 | 91 | 1 | 91 | 9,90E-49 | 182 | 100 | sp\|P0A218\|MERP_ENTCL |
| 1818.2_plasmid_1 | merP | *Phytobacter ursingii* | Pu-PT4i | 35 | HCGLCF_0214 | sp\|P0A218\|MERP_ENTCL | 100 | 91 | 0 | 0 | 1 | 91 | 1 | 91 | 9,90E-49 | 182 | 100 | sp\|P0A218\|MERP_ENTCL |
| 1818.2_plasmid_1 | merR | *Phytobacter ursingii* | Pu-PT4i | 35 | HCGLCF_0138 | BAC0689\|merR\|tr\|Q934S8\|Q934S8_THIFE | 88.742 | 151 | 17 | 0 | 1 | 151 | 1 | 151 | 1.76e-98 | 275 | 100 | BAC0689\|merR\|tr\|Q934S8\|Q934S8_THIFE |
| 1818.2_plasmid_1 | merR | *Phytobacter ursingii* | Pu-PT4i | 35 | HCGLCF_0216 | BAC0689\|merR\|tr\|Q934S8\|Q934S8_THIFE | 88.742 | 151 | 17 | 0 | 1 | 151 | 1 | 151 | 1.76e-98 | 275 | 100 | BAC0689\|merR\|tr\|Q934S8\|Q934S8_THIFE |
| 1818.2_plasmid_1 | merT | *Phytobacter ursingii* | Pu-PT4i | 35 | HCGLCF_0137 | sp\|P94700\|MERT_ENTAG | 100 | 120 | 0 | 0 | 2 | 121 | 7 | 126 | 2.75e-84 | 237 | 99 | sp\|P94700\|MERT_ENTAG |
| 1818.2_plasmid_1 | merT | *Phytobacter ursingii* | Pu-PT4i | 35 | HCGLCF_0215 | sp\|P94700\|MERT_ENTAG | 100 | 126 | 0 | 0 | 1 | 126 | 1 | 126 | 2,49E-73 | 250 | 100 | sp\|P94700\|MERT_ENTAG |
| 1818.2_plasmid_1 | pcoA | *Phytobacter ursingii* | Pu-PT4i | 35 | HCGLCF_0056 | BAC0303\|pcoA\|sp\|Q47452\|PCOA_ECOLX | 100 | 605 | 0 | 0 | 1 | 605 | 1 | 605 | 0 | 1255 | 100 | BAC0303\|pcoA\|sp\|Q47452\|PCOA_ECOLX |
| 1818.2_plasmid_1 | pcoB | *Phytobacter ursingii* | Pu-PT4i | 35 | HCGLCF_0057 | BAC0304\|pcoB\|sp\|Q47453\|PCOB_ECOLX | 99.662 | 296 | 1 | 0 | 3 | 298 | 1 | 296 | 0 | 608 | 99 | BAC0304\|pcoB\|sp\|Q47453\|PCOB_ECOLX |
| 1818.2_plasmid_1 | pcoC | *Phytobacter ursingii* | Pu-PT4i | 35 | HCGLCF_0058 | BAC0305\|pcoC\|sp\|Q47454\|PCOC_ECOLX | 100 | 126 | 0 | 0 | 1 | 126 | 1 | 126 | 1,04E-75 | 256 | 100 | BAC0305\|pcoC\|sp\|Q47454\|PCOC_ECOLX |
| 1818.2_plasmid_1 | pcoD | *Phytobacter ursingii* | Pu-PT4i | 35 | HCGLCF_0059 | BAC0306\|pcoD\|sp\|Q47455\|PCOD_ECOLX | 100 | 309 | 0 | 0 | 1 | 309 | 1 | 309 | 0 | 612 | 100 | BAC0306\|pcoD\|sp\|Q47455\|PCOD_ECOLX |
| 1818.2_plasmid_1 | pcoE | *Phytobacter ursingii* | Pu-PT4i | 35 | HCGLCF_0062 | BAC0307\|pcoE\|sp\|Q47459\|PCOE_ECOLX | 90.972 | 144 | 13 | 0 | 1 | 144 | 1 | 144 | 1.94e-83 | 237 | 100 | BAC0307\|pcoE\|sp\|Q47459\|PCOE_ECOLX |
| 1818.2_plasmid_1 | pcoE | *Phytobacter ursingii* | Pu-PT4i | 35 | HCGLCF_0096 | BAC0307\|pcoE\|sp\|Q47459\|PCOE_ECOLX | 91.667 | 144 | 12 | 0 | 1 | 144 | 1 | 144 | 2.98e-86 | 244 | 100 | BAC0307\|pcoE\|sp\|Q47459\|PCOE_ECOLX |
| 1818.2_plasmid_1 | pcoR | *Phytobacter ursingii* | Pu-PT4i | 35 | HCGLCF_0060 | BAC0308\|pcoR\|sp\|Q47456\|PCOR_ECOLX | 100 | 226 | 0 | 0 | 1 | 226 | 1 | 226 | 6,75E-153 | 457 | 100 | BAC0308\|pcoR\|sp\|Q47456\|PCOR_ECOLX |
| 1818.2_plasmid_1 | pcoS | *Phytobacter ursingii* | Pu-PT4i | 35 | HCGLCF_0061 | BAC0309\|pcoS\|sp\|Q47457\|PCOS_ECOLX | 98.712 | 466 | 6 | 0 | 1 | 466 | 1 | 466 | 0 | 945 | 100 | BAC0309\|pcoS\|sp\|Q47457\|PCOS_ECOLX |
| 1818.2_plasmid_1 | pcoS | *Phytobacter ursingii* | Pu-PT4i | 35 | HCGLCF_0097 | BAC0309\|pcoS\|sp\|Q47457\|PCOS_ECOLX | 97.681 | 345 | 8 | 0 | 1 | 345 | 122 | 466 | 0 | 696 | 100 | BAC0309\|pcoS\|sp\|Q47457\|PCOS_ECOLX |
| 1818.2_plasmid_1 | qacEdelta1 | *Phytobacter ursingii* | Pu-PT4i | 35 | HCGLCF_0159 | BAC0323\|qacEdelta1\|tr\|Q7BQY4\|Q7BQY4_P | 100 | 115 | 0 | 0 | 1 | 115 | 1 | 115 | 2,07E-61 | 219 | 100 | BAC0323\|qacEdelta1\|tr\|Q7BQY4\|Q7BQY4_PS |
| 1818.2_plasmid_1 | rcnR/yohL | *Phytobacter ursingii* | Pu-PT4i | 35 | HCGLCF_0094 | BAC0332\|rcnR/yohL\|sp\|P64530\|RCNR_ECO | 92.222 | 90 | 7 | 0 | 1 | 90 | 1 | 90 | 1,14E-41 | 167 | 100 | BAC0332\|rcnR/yohL\|sp\|P64530\|RCNR_ECOL |
| 1818.2_plasmid_1 | silA | *Phytobacter ursingii* | Pu-PT4i | 35 | HCGLCF_0049 | BAC0341\|silA\|sp\|Q9ZHC9\|SILA_SALTM | 99.046 | 1048 | 10 | 0 | 1 | 1048 | 1 | 1048 | 0 | 2102 | 100 | BAC0341\|silA\|sp\|Q9ZHC9\|SILA_SALTM |
| 1818.2_plasmid_1 | silB | *Phytobacter ursingii* | Pu-PT4i | 35 | HCGLCF_0048 | BAC0342\|silB\|sp\|Q9ZHD0\|SILB_SALTM | 96.047 | 430 | 17 | 0 | 1 | 430 | 1 | 430 | 0 | 857 | 100 | BAC0342\|silB\|sp\|Q9ZHD0\|SILB_SALTM |
| 1818.2_plasmid_1 | silC | *Phytobacter ursingii* | Pu-PT4i | 35 | HCGLCF_0046 | BAC0343\|silC\|sp\|Q9ZHD2\|SILC_SALTM | 96.746 | 461 | 15 | 0 | 1 | 461 | 1 | 461 | 0 | 908 | 100 | BAC0343\|silC\|sp\|Q9ZHD2\|SILC_SALTM |
| 1818.2_plasmid_1 | silE | *Phytobacter ursingii* | Pu-PT4i | 35 | HCGLCF_0043 | BAC0344\|silE\|sp\|Q9Z4N3\|SILE_SALTM | 86.014 | 143 | 20 | 0 | 1 | 143 | 1 | 143 | 3,92E-72 | 248 | 100 | BAC0344\|silE\|sp\|Q9Z4N3\|SILE_SALTM |
| 1818.2_plasmid_1 | silF | *Phytobacter ursingii* | Pu-PT4i | 35 | HCGLCF_0047 | tr\|R4WBT7\|R4WBT7_KLEPN | 97.436 | 117 | 3 | 0 | 1 | 117 | 1 | 117 | 1.37e-82 | 232 | 100 | tr\|R4WBT7\|R4WBT7_KLEPN |
| 1818.2_plasmid_1 | silP | *Phytobacter ursingii* | Pu-PT4i | 35 | HCGLCF_0051 | BAC0346\|silP\|sp\|Q9ZHC7\|SILP_SALTM | 98.403 | 814 | 12 | 1 | 1 | 813 | 11 | 824 | 0 | 1629 | 100 | BAC0346\|silP\|sp\|Q9ZHC7\|SILP_SALTM |
| 1818.2_plasmid_1 | silR | *Phytobacter ursingii* | Pu-PT4i | 35 | HCGLCF_0045 | BAC0347\|silR\|sp\|Q9ZHD3\|SILR_SALTM | 92.982 | 228 | 14 | 2 | 1 | 226 | 1 | 228 | 1,07E-136 | 419 | 100 | BAC0347\|silR\|sp\|Q9ZHD3\|SILR_SALTM |
| 1818.2_plasmid_1 | silS | *Phytobacter ursingii* | Pu-PT4i | 35 | HCGLCF_0044 | BAC0348\|silS\|sp\|Q9ZHD4\|SILS_SALTM | 91.498 | 494 | 38 | 3 | 1 | 490 | 1 | 494 | 0 | 907 | 99 | BAC0348\|silS\|sp\|Q9ZHD4\|SILS_SALTM |
| 18280_chromosome | acrA | *Phytobacter diazotrophicus* | Pd-PT2 | | MMEBJK_03903 | BAC0005\|acrA\|sp\|P0AE06\|ACRA_ECOLI | 84.171 | 398 | 62 | 1 | 1 | 398 | 1 | 397 | 0 | 642 | 100 | BAC0005\|acrA\|sp\|P0AE06\|ACRA_ECOLI |
| 18280_chromosome | acrB | *Phytobacter diazotrophicus* | Pd-PT2 | | MMEBJK_03904 | BAC0006\|acrB\|sp\|P31224\|ACRB_ECOLI | 89.323 | 1049 | 112 | 0 | 1 | 1049 | 1 | 1049 | 0 | 1909 | 100 | BAC0006\|acrB\|sp\|P31224\|ACRB_ECOLI |
| 18280_chromosome | acrD | *Phytobacter diazotrophicus* | Pd-PT2 | | MMEBJK_02894 | BAC0563\|acrD\|tr\|Q8ZN77\|Q8ZN77_SALTY | 90.821 | 1035 | 95 | 0 | 1 | 1035 | 1 | 1035 | 0 | 1950 | 99 | BAC0563\|acrD\|tr\|Q8ZN77\|Q8ZN77_SALTY |
| 18280_chromosome | actP/yjcG | *Phytobacter diazotrophicus* | Pd-PT2 | | MMEBJK_00027 | BAC0564\|actP/yjcG\|sp\|P32705\|ACTP_ECOL | 90.893 | 549 | 50 | 0 | 1 | 549 | 1 | 549 | 0 | 1010 | 100 | BAC0564\|actP/yjcG\|sp\|P32705\|ACTP_ECOLI |
| 18280_chromosome | arsB | *Phytobacter diazotrophicus* | Pd-PT2 | | MMEBJK_04700 | BAC0577\|arsB\|sp\|P74985\|ARSB_YEREN | 90.676 | 429 | 40 | 0 | 1 | 429 | 1 | 429 | 0 | 767 | 100 | BAC0577\|arsB\|sp\|P74985\|ARSB_YEREN |
| 18280_chromosome | arsC | *Phytobacter diazotrophicus* | Pd-PT2 | | MMEBJK_01609 | BAC0584\|arsC\|sp\|O50595\|ARSC_ACIMA | 92.199 | 141 | 11 | 0 | 1 | 141 | 1 | 141 | 1,37E-79 | 267 | 100 | BAC0584\|arsC\|sp\|O50595\|ARSC_ACIMA |
| 18280_chromosome | arsC | *Phytobacter diazotrophicus* | Pd-PT2 | | MMEBJK_04701 | BAC0584\|arsC\|sp\|O50595\|ARSC_ACIMA | 83.688 | 141 | 23 | 0 | 1 | 141 | 1 | 141 | 8.91e-92 | 258 | 100 | BAC0584\|arsC\|sp\|O50595\|ARSC_ACIMA |
| 18280_chromosome | arsH | *Phytobacter diazotrophicus* | Pd-PT2 | | MMEBJK_04698 | BAC0034\|arsH\|tr\|E8PS81\|E8PS81_YERPE | 91.81 | 232 | 19 | 0 | 1 | 232 | 1 | 232 | 2.06e-164 | 449 | 100 | BAC0034\|arsH\|tr\|E8PS81\|E8PS81_YERPE |
| 18280_chromosome | arsR | *Phytobacter diazotrophicus* | Pd-PT2 | | MMEBJK_04699 | BAC0588\|arsR\|tr\|P74986\|P74986_YEREN | 82.178 | 101 | 17 | 1 | 1 | 100 | 1 | 101 | 6.64e-59 | 172 | 94 | BAC0588\|arsR\|tr\|P74986\|P74986_YEREN |
| 18280_chromosome | baeR | *Phytobacter diazotrophicus* | Pd-PT2 | | MMEBJK_04467 | BAC0039\|baeR\|sp\|P69228\|BAER_ECOLI | 93.333 | 240 | 16 | 0 | 1 | 240 | 1 | 240 | 2,21E-152 | 459 | 100 | BAC0039\|baeR\|sp\|P69228\|BAER_ECOLI |
| 18280_chromosome | bcr | *Phytobacter diazotrophicus* | Pd-PT2 | | MMEBJK_02656 | BAC0041\|bcr\|sp\|P28246\|BCR_ECOLI | 85.859 | 396 | 56 | 0 | 1 | 396 | 1 | 396 | 0 | 661 | 99 | BAC0041\|bcr\|sp\|P28246\|BCR_ECOLI |
| 18280_chromosome | bhsA/ycfR/com | *Phytobacter diazotrophicus* | Pd-PT2 | | MMEBJK_01197 | BAC0049\|bhsA/ycfR/comC\|sp\|P0AB40\|BHSA | 80 | 85 | 17 | 0 | 1 | 85 | 1 | 85 | 3,83E-31 | 140 | 100 | BAC0049\|bhsA/ycfR/comC\|sp\|P0AB40\|BHSA_ |
| 18280_chromosome | chrA | *Phytobacter diazotrophicus* | Pd-PT2 | | MMEBJK_01910 | tr\|A0ABN6LZT4\|A0ABN6LZT4_9ENTR | 100 | 459 | 0 | 0 | 1 | 459 | 1 | 459 | 0 | 901 | 100 | tr\|A0ABN6LZT4\|A0ABN6LZT4_9ENTR |
| 18280_chromosome | chrB | *Phytobacter diazotrophicus* | Pd-PT2 | | MMEBJK_01909 | tr\|A0ABN6LZX9\|A0ABN6LZX9_9ENTR | 100 | 325 | 0 | 0 | 1 | 325 | 1 | 325 | 0 | 665 | 100 | tr\|A0ABN6LZX9\|A0ABN6LZX9_9ENTR |
| 18280_chromosome | copA | *Phytobacter diazotrophicus* | Pd-PT2 | | MMEBJK_03882 | BAC0725\|copA\|sp\|Q59385\|COPA_ECOLI | 84.772 | 834 | 126 | 1 | 1 | 833 | 1 | 834 | 0 | 1390 | 100 | BAC0725\|copA\|sp\|Q59385\|COPA_ECOLI |
| 18280_chromosome | corA | *Phytobacter diazotrophicus* | Pd-PT2 | | MMEBJK_00198 | BAC0641\|corA\|sp\|P0A2R8\|CORA_SALTY | 95.253 | 316 | 15 | 0 | 1 | 316 | 1 | 316 | 0 | 616 | 100 | BAC0641\|corA\|sp\|P0A2R8\|CORA_SALTY |
| 18280_chromosome | corC | *Phytobacter diazotrophicus* | Pd-PT2 | | MMEBJK_02220 | BAC0088\|corC\|sp\|P0A2L3\|CORC_SALTY | 93.493 | 292 | 18 | 1 | 1 | 291 | 1 | 292 | 0 | 526 | 100 | BAC0088\|corC\|sp\|P0A2L3\|CORC_SALTY |
| 18280_chromosome | corD | *Phytobacter diazotrophicus* | Pd-PT2 | | MMEBJK_03267 | BAC0644\|corD\|sp\|Q56017\|APAG_SALTY | 85.6 | 125 | 18 | 0 | 1 | 125 | 1 | 125 | 1,25E-61 | 221 | 100 | BAC0644\|corD\|sp\|Q56017\|APAG_SALTY |
| 18280_chromosome | cpxA | *Phytobacter diazotrophicus* | Pd-PT2 | | MMEBJK_00320 | BAC0532\|cpxA\|tr\|C4WZK5\|C4WZK5_KLEPN | 94.53 | 457 | 25 | 0 | 1 | 457 | 1 | 457 | 0 | 822 | 100 | BAC0532\|cpxA\|tr\|C4WZK5\|C4WZK5_KLEPN |
| 18280_chromosome | cpxR | *Phytobacter diazotrophicus* | Pd-PT2 | | MMEBJK_00319 | BAC0533\|cpxR\|tr\|C4WZK6\|C4WZK6_KLEPN | 96.121 | 232 | 9 | 0 | 1 | 232 | 1 | 232 | 4.62e-155 | 425 | 100 | BAC0533\|cpxR\|tr\|C4WZK6\|C4WZK6_KLEPN |
| 18280_chromosome | cueR/ybbI | *Phytobacter diazotrophicus* | Pd-PT2 | | MMEBJK_03881 | BAC0105\|cueR/ybbI\|sp\|P0A9G4\|CUER_ECO | 84.328 | 134 | 21 | 0 | 1 | 134 | 1 | 134 | 2.51e-86 | 243 | 97 | BAC0105\|cueR/ybbI\|sp\|P0A9G4\|CUER_ECOL |
| 18280_chromosome | cutA | *Phytobacter diazotrophicus* | Pd-PT2 | | MMEBJK_05659 | BAC0113\|cutA\|sp\|P69488\|CUTA_ECOLI | 80.392 | 102 | 20 | 0 | 6 | 107 | 11 | 112 | 8.94e-61 | 177 | 95 | BAC0113\|cutA\|sp\|P69488\|CUTA_ECOLI |
| 18280_chromosome | cutE/lnt | *Phytobacter diazotrophicus* | Pd-PT2 | | MMEBJK_02219 | BAC0115\|cutE/lnt\|sp\|P23930\|LNT_ECOLI | 83.203 | 512 | 86 | 0 | 1 | 512 | 1 | 512 | 0 | 880 | 100 | BAC0115\|cutE/lnt\|sp\|P23930\|LNT_ECOLI |
| 18280_chromosome | dsbA | *Phytobacter diazotrophicus* | Pd-PT2 | | MMEBJK_00381 | BAC0136\|dsbA\|sp\|P0AEG4\|DSBA_ECOLI | 80.769 | 208 | 39 | 1 | 1 | 207 | 1 | 208 | 3,51E-114 | 360 | 100 | BAC0136\|dsbA\|sp\|P0AEG4\|DSBA_ECOLI |
| 18280_chromosome | dsbB | *Phytobacter diazotrophicus* | Pd-PT2 | | MMEBJK_04823 | BAC0137\|dsbB\|sp\|P0A6M2\|DSBB_ECOLI | 82.955 | 176 | 30 | 0 | 1 | 176 | 1 | 176 | 1.18e-112 | 313 | 100 | BAC0137\|dsbB\|sp\|P0A6M2\|DSBB_ECOLI |
| 18280_chromosome | dsbC | *Phytobacter diazotrophicus* | Pd-PT2 | | MMEBJK_03713 | BAC0138\|dsbC\|sp\|P0AEG6\|DSBC_ECOLI | 82.278 | 237 | 41 | 1 | 1 | 237 | 1 | 236 | 1.87e-149 | 411 | 100 | BAC0138\|dsbC\|sp\|P0AEG6\|DSBC_ECOLI |
| 18280_chromosome | emmdR | *Phytobacter diazotrophicus* | Pd-PT2 | | MMEBJK_05624 | BAC0146\|emmdR\|tr\|D5CJ69\|D5CJ69_ENTC | 89.542 | 459 | 48 | 0 | 1 | 459 | 1 | 459 | 0 | 825 | 99 | BAC0146\|emmdR\|tr\|D5CJ69\|D5CJ69_ENTCC |
| 18280_chromosome | emrA | *Phytobacter diazotrophicus* | Pd-PT2 | | MMEBJK_03472 | BAC0147\|emrA\|sp\|P27303\|EMRA_ECOLI | 83.077 | 390 | 66 | 0 | 1 | 390 | 1 | 390 | 0 | 659 | 100 | BAC0147\|emrA\|sp\|P27303\|EMRA_ECOLI |
| 18280_chromosome | emrB | *Phytobacter diazotrophicus* | Pd-PT2 | | MMEBJK_03473 | BAC0148\|emrB\|sp\|P0AEJ0\|EMRB_ECOLI | 94.024 | 502 | 30 | 0 | 1 | 502 | 1 | 502 | 0 | 939 | 98 | BAC0148\|emrB\|sp\|P0AEJ0\|EMRB_ECOLI |
| 18280_chromosome | emrD | *Phytobacter diazotrophicus* | Pd-PT2 | | MMEBJK_00462 | BAC0149\|emrD\|sp\|P31442\|EMRD_ECOLI | 82.564 | 390 | 68 | 0 | 1 | 390 | 1 | 390 | 0 | 567 | 94 | BAC0149\|emrD\|sp\|P31442\|EMRD_ECOLI |
| 18280_chromosome | emrR | *Phytobacter diazotrophicus* | Pd-PT2 | | MMEBJK_03471 | BAC0559\|emrR\|sp\|P0ACR9\|MPRA_ECOLI | 91.429 | 175 | 15 | 0 | 1 | 175 | 1 | 175 | 1,52E-105 | 335 | 99 | BAC0559\|emrR\|sp\|P0ACR9\|MPRA_ECOLI |
| 18280_chromosome | fabI | *Phytobacter diazotrophicus* | Pd-PT2 | | MMEBJK_04313 | BAC0156\|fabI\|sp\|P0AEK4\|FABI_ECOLI | 93.893 | 262 | 16 | 0 | 1 | 262 | 1 | 262 | 0 | 510 | 100 | BAC0156\|fabI\|sp\|P0AEK4\|FABI_ECOLI |
| 18280_chromosome | fieF/yiip | *Phytobacter diazotrophicus* | Pd-PT2 | | MMEBJK_00317 | BAC0167\|fieF/yiip\|sp\|P69380\|FIEF_ECOLI | 88.356 | 292 | 34 | 0 | 1 | 292 | 1 | 292 | 0 | 516 | 99 | BAC0167\|fieF/yiip\|sp\|P69380\|FIEF_ECOLI |
| 18280_chromosome | glpF | *Phytobacter diazotrophicus* | Pd-PT2 | | MMEBJK_00304 | BAC0181\|glpF\|sp\|P0AER0\|GLPF_ECOLI | 89.362 | 282 | 29 | 1 | 1 | 282 | 1 | 281 | 0 | 515 | 100 | BAC0181\|glpF\|sp\|P0AER0\|GLPF_ECOLI |
| 18280_chromosome | ibpA | *Phytobacter diazotrophicus* | Pd-PT2 | | MMEBJK_00452 | BAC0194\|ibpA\|sp\|P0C054\|IBPA_ECOLI | 94.161 | 137 | 8 | 0 | 1 | 137 | 1 | 137 | 9,34E-80 | 265 | 100 | BAC0194\|ibpA\|sp\|P0C054\|IBPA_ECOLI |
| 18280_chromosome | ibpB | *Phytobacter diazotrophicus* | Pd-PT2 | | MMEBJK_00453 | BAC0195\|ibpB\|sp\|P0C058\|IBPB_ECOLI | 80.986 | 142 | 27 | 0 | 1 | 142 | 1 | 142 | 2,54E-70 | 244 | 100 | BAC0195\|ibpB\|sp\|P0C058\|IBPB_ECOLI |
| 18280_chromosome | iclR | *Phytobacter diazotrophicus* | Pd-PT2 | | MMEBJK_00099 | BAC0196\|iclR\|sp\|P16528\|ICLR_ECOLI | 87.591 | 274 | 34 | 0 | 1 | 274 | 1 | 274 | 0 | 497 | 99 | BAC0196\|iclR\|sp\|P16528\|ICLR_ECOLI |
| 18280_chromosome | kexD | *Phytobacter diazotrophicus* | Pd-PT2 | | MMEBJK_01531 | BAC0492\|kexD\|tr\|A6TA71\|A6TA71_KLEP7 | 86.017 | 1037 | 145 | 0 | 1 | 1037 | 1 | 1037 | 0 | 1835 | 99 | BAC0492\|kexD\|tr\|A6TA71\|A6TA71_KLEP7 |
| 18280_chromosome | kpnE | *Phytobacter diazotrophicus* | Pd-PT2 | | MMEBJK_01629 | BAC0476\|kpnE\|tr\|C4X7Z3\|C4X7Z3_KLEPN | 81.667 | 120 | 22 | 0 | 1 | 120 | 1 | 120 | 1.63e-65 | 189 | 100 | BAC0476\|kpnE\|tr\|C4X7Z3\|C4X7Z3_KLEPN |
| 18280_chromosome | kpnF | *Phytobacter diazotrophicus* | Pd-PT2 | | MMEBJK_01630 | BAC0477\|kpnF\|tr\|C4X7Z4\|C4X7Z4_KLEPN | 83.486 | 109 | 18 | 0 | 1 | 109 | 1 | 109 | 6.4e-63 | 182 | 100 | BAC0477\|kpnF\|tr\|C4X7Z4\|C4X7Z4_KLEPN |
| 18280_chromosome | kpnO | *Phytobacter diazotrophicus* | Pd-PT2 | | MMEBJK_02674 | BAC0529\|kpnO\|tr\|C4XBC3\|C4XBC3_KLEPN | 82.667 | 375 | 53 | 3 | 1 | 373 | 1 | 365 | 0 | 607 | 100 | BAC0529\|kpnO\|tr\|C4XBC3\|C4XBC3_KLEPN |
| 18280_chromosome | marA | *Phytobacter diazotrophicus* | Pd-PT2 | | MMEBJK_01711 | BAC0560\|marA\|sp\|P0ACH5\|MARA_ECOLI | 92.126 | 127 | 10 | 0 | 1 | 127 | 1 | 127 | 2,63E-71 | 245 | 100 | BAC0560\|marA\|sp\|P0ACH5\|MARA_ECOLI |
| 18280_chromosome | marR | *Phytobacter diazotrophicus* | Pd-PT2 | | MMEBJK_01712 | BAC0561\|marR\|sp\|P27245\|MARR_ECOLI | 87.5 | 144 | 18 | 0 | 11 | 154 | 1 | 144 | 5,68E-79 | 266 | 94 | BAC0561\|marR\|sp\|P27245\|MARR_ECOLI |
| 18280_chromosome | mdfA/cmr | *Phytobacter diazotrophicus* | Pd-PT2 | | MMEBJK_02414 | BAC0208\|mdfA/cmr\|sp\|P0AEY8\|MDFA_ECO | 87.286 | 409 | 52 | 0 | 1 | 409 | 1 | 409 | 0 | 716 | 99 | BAC0208\|mdfA/cmr\|sp\|P0AEY8\|MDFA_ECOL |
| 18280_chromosome | mdtB/yegN | *Phytobacter diazotrophicus* | Pd-PT2 | | MMEBJK_04463 | BAC0211\|mdtB/yegN\|sp\|P76398\|MDTB_ECO | 90.288 | 1040 | 101 | 0 | 1 | 1040 | 1 | 1040 | 0 | 1839 | 100 | BAC0211\|mdtB/yegN\|sp\|P76398\|MDTB_ECOL |
| 18280_chromosome | mdtC/yegO | *Phytobacter diazotrophicus* | Pd-PT2 | | MMEBJK_04464 | BAC0212\|mdtC/yegO\|sp\|P76399\|MDTC_ECO | 89.756 | 1025 | 105 | 0 | 1 | 1025 | 1 | 1025 | 0 | 1823 | 100 | BAC0212\|mdtC/yegO\|sp\|P76399\|MDTC_ECO |
| 18280_chromosome | mdtG/yceE | *Phytobacter diazotrophicus* | Pd-PT2 | | MMEBJK_01136 | BAC0215\|mdtG/yceE\|sp\|P25744\|MDTG_ECO | 83.168 | 404 | 68 | 0 | 2 | 405 | 5 | 408 | 0 | 660 | 99 | BAC0215\|mdtG/yceE\|sp\|P25744\|MDTG_ECO |
| 18280_chromosome | mdtK/ydhE | *Phytobacter diazotrophicus* | Pd-PT2 | | MMEBJK_01431 | BAC0218\|mdtK/ydhE\|sp\|P37340\|MDTK_ECO | 89.059 | 457 | 50 | 0 | 1 | 457 | 1 | 457 | 0 | 813 | 100 | BAC0218\|mdtK/ydhE\|sp\|P37340\|MDTK_ECOL |
| 18280_chromosome | mgtA | *Phytobacter diazotrophicus* | Pd-PT2 | | MMEBJK_04896 | BAC0087\|mgtA\|sp\|P0ABB8\|ATMA_ECOLI | 85.128 | 901 | 131 | 1 | 1 | 901 | 1 | 898 | 0 | 1600 | 100 | BAC0087\|mgtA\|sp\|P0ABB8\|ATMA_ECOLI |
| 18280_chromosome | mntH/yfeP | *Phytobacter diazotrophicus* | Pd-PT2 | | MMEBJK_02853 | BAC0251\|mntH/yfeP\|sp\|P0A769\|MNTH_ECO | 90.291 | 412 | 40 | 0 | 1 | 412 | 1 | 412 | 0 | 731 | 100 | BAC0251\|mntH/yfeP\|sp\|P0A769\|MNTH_ECOL |
| 18280_chromosome | mntP/yebN | *Phytobacter diazotrophicus* | Pd-PT2 | | MMEBJK_04724 | BAC0252\|mntP/yebN\|sp\|P76264\|MNTP_ECO | 82.258 | 186 | 33 | 0 | 1 | 186 | 1 | 186 | 8.51e-113 | 315 | 99 | BAC0252\|mntP/yebN\|sp\|P76264\|MNTP_ECO |
| 18280_chromosome | mntR | *Phytobacter diazotrophicus* | Pd-PT2 | | MMEBJK_02361 | BAC0253\|mntR\|sp\|P0A9F1\|MNTR_ECOLI | 89.542 | 153 | 15 | 1 | 1 | 152 | 1 | 153 | 6,73E-81 | 269 | 97 | BAC0253\|mntR\|sp\|P0A9F1\|MNTR_ECOLI |
| 18280_chromosome | modA | *Phytobacter diazotrophicus* | Pd-PT2 | | MMEBJK_02303 | BAC0609\|modA\|sp\|P37329\|MODA_ECOLI | 83.529 | 255 | 42 | 0 | 1 | 255 | 1 | 255 | 2,40E-144 | 441 | 99 | BAC0609\|modA\|sp\|P37329\|MODA_ECOLI |
| 18280_chromosome | modB | *Phytobacter diazotrophicus* | Pd-PT2 | | MMEBJK_02304 | BAC0610\|modB\|sp\|P0AF01\|MODB_ECOLI | 91.703 | 229 | 19 | 0 | 1 | 229 | 1 | 229 | 1.23e-140 | 388 | 100 | BAC0610\|modB\|sp\|P0AF01\|MODB_ECOLI |
| 18280_chromosome | modC | *Phytobacter diazotrophicus* | Pd-PT2 | | MMEBJK_02305 | BAC0611\|modC\|sp\|P09833\|MODC_ECOLI | 85.795 | 352 | 50 | 0 | 1 | 352 | 1 | 352 | 0 | 582 | 100 | BAC0611\|modC\|sp\|P09833\|MODC_ECOLI |
| 18280_chromosome | modE | *Phytobacter diazotrophicus* | Pd-PT2 | | MMEBJK_02300 | BAC0608\|modE\|sp\|P0A9G8\|MODE_ECOLI | 82.443 | 262 | 46 | 0 | 1 | 262 | 1 | 262 | 6.65e-142 | 394 | 100 | BAC0608\|modE\|sp\|P0A9G8\|MODE_ECOLI |
| 18280_chromosome | ncrA | *Phytobacter diazotrophicus* | Pd-PT2 | | MMEBJK_01905 | BAC0263\|ncrA\|tr\|Q06VT3\|Q06VT3_9BACT | 100 | 432 | 0 | 0 | 1 | 432 | 1 | 432 | 0 | 865 | 100 | BAC0263\|ncrA\|tr\|Q06VT3\|Q06VT3_9BACT |
| 18280_chromosome | ncrB | *Phytobacter diazotrophicus* | Pd-PT2 | | MMEBJK_01904 | BAC0264\|ncrB\|tr\|Q06VT2\|Q06VT2_9BACT | 100 | 89 | 0 | 0 | 1 | 89 | 1 | 89 | 1.15e-61 | 177 | 100 | BAC0264\|ncrB\|tr\|Q06VT2\|Q06VT2_9BACT |
| 18280_chromosome | ncrC | *Phytobacter diazotrophicus* | Pd-PT2 | | MMEBJK_01903 | BAC0265\|ncrC\|tr\|D5CKG5\|D5CKG5_ENTCC | 100 | 376 | 0 | 0 | 1 | 376 | 1 | 376 | 0 | 768 | 100 | BAC0265\|ncrC\|tr\|D5CKG5\|D5CKG5_ENTCC |
| 18280_chromosome | ncrY | *Phytobacter diazotrophicus* | Pd-PT2 | | MMEBJK_01902 | BAC0266\|ncrY\|tr\|Q06VT0\|Q06VT0_9BACT | 100 | 136 | 0 | 0 | 1 | 136 | 5 | 140 | 1,67E-85 | 282 | 100 | BAC0266\|ncrY\|tr\|Q06VT0\|Q06VT0_9BACT |
| 18280_chromosome | nfsA | *Phytobacter diazotrophicus* | Pd-PT2 | | MMEBJK_02429 | BAC0540\|nfsA\|sp\|P17117\|NFSA_ECOLI | 81.667 | 240 | 44 | 0 | 1 | 240 | 1 | 240 | 5,54E-129 | 397 | 100 | BAC0540\|nfsA\|sp\|P17117\|NFSA_ECOLI |

| | | | | | | | | | | | | | | | | | |
|---|---|---|---|---|---|---|---|---|---|---|---|---|---|---|---|---|---|
| 18280_chromosome | nikA | *Phytobacter diazotrophicus* | Pd-PT2 | MMEBJK_00749 | BAC0270\|nikA\|sp\|P33590\|NIKA_ECOLI | 80.88 | 523 | 100 | 0 | 1 | 523 | 2 | 524 | 0 | 899 | 100 | BAC0270\|nikA\|sp\|P33590\|NIKA_ECOLI |
| 18280_chromosome | nikB | *Phytobacter diazotrophicus* | Pd-PT2 | MMEBJK_00748 | BAC0271\|nikB\|sp\|P33591\|NIKB_ECOLI | 84.395 | 314 | 49 | 0 | 1 | 314 | 1 | 314 | 0 | 549 | 100 | BAC0271\|nikB\|sp\|P33591\|NIKB_ECOLI |
| 18280_chromosome | nikC | *Phytobacter diazotrophicus* | Pd-PT2 | MMEBJK_00747 | BAC0272\|nikC\|sp\|P0AFA9\|NIKC_ECOLI | 84.477 | 277 | 43 | 0 | 1 | 277 | 1 | 277 | 5.59e-163 | 449 | 100 | BAC0272\|nikC\|sp\|P0AFA9\|NIKC_ECOLI |
| 18280_chromosome | nikR | *Phytobacter diazotrophicus* | Pd-PT2 | MMEBJK_00744 | BAC0275\|nikR\|sp\|P0A6Z6\|NIKR_ECOLI | 82.576 | 132 | 23 | 0 | 1 | 132 | 1 | 132 | 1.74e-68 | 199 | 89 | BAC0275\|nikR\|sp\|P0A6Z6\|NIKR_ECOLI |
| 18280_chromosome | oqxA | *Phytobacter diazotrophicus* | Pd-PT2 | MMEBJK_04690 | BAC0294\|oqxA\|tr\|Q69HW3\|Q69HW3_ECOL | 90.537 | 391 | 37 | 0 | 1 | 391 | 1 | 391 | 0 | 683 | 100 | BAC0294\|oqxA\|tr\|Q69HW3\|Q69HW3_ECOLX |
| 18280_chromosome | oqxB | *Phytobacter diazotrophicus* | Pd-PT2 | MMEBJK_04691 | BAC0295\|oqxB\|tr\|Q69HW2\|Q69HW2_ECOL | 96.952 | 1050 | 32 | 0 | 1 | 1050 | 1 | 1050 | 0 | 2056 | 100 | BAC0295\|oqxB\|tr\|Q69HW2\|Q69HW2_ECOLX |
| 18280_chromosome | ostA/lptD | *Phytobacter diazotrophicus* | Pd-PT2 | MMEBJK_03271 | BAC0296\|ostA/lptD\|sp\|P31554\|LPTD_ECOLI | 81.783 | 785 | 138 | 4 | 9 | 789 | 1 | 784 | 0 | 1358 | 99 | BAC0296\|ostA/lptD\|sp\|P31554\|LPTD_ECOLI |
| 18280_chromosome | oxyRkp | *Phytobacter diazotrophicus* | Pd-PT2 | MMEBJK_00266 | BAC0536\|oxyRkp\|tr\|C4WZN6\|C4WZN6_KLE | 97.705 | 305 | 7 | 0 | 1 | 305 | 1 | 305 | 0 | 611 | 100 | BAC0536\|oxyRkp\|tr\|C4WZN6\|C4WZN6_KLEP |
| 18280_chromosome | pcoA | *Phytobacter diazotrophicus* | Pd-PT2 | MMEBJK_05283 | BAC0303\|pcoA\|sp\|Q47452\|PCOA_ECOLX | 100 | 605 | 0 | 0 | 1 | 605 | 1 | 605 | 0 | 1255 | 100 | BAC0303\|pcoA\|sp\|Q47452\|PCOA_ECOLX |
| 18280_chromosome | pcoB | *Phytobacter diazotrophicus* | Pd-PT2 | MMEBJK_05284 | BAC0304\|pcoB\|sp\|Q47453\|PCOB_ECOLX | 99.662 | 296 | 1 | 0 | 3 | 298 | 1 | 296 | 0 | 605 | 99 | BAC0304\|pcoB\|sp\|Q47453\|PCOB_ECOLX |
| 18280_chromosome | pcoC | *Phytobacter diazotrophicus* | Pd-PT2 | MMEBJK_05285 | BAC0305\|pcoC\|sp\|Q47454\|PCOC_ECOLX | 100 | 126 | 0 | 0 | 1 | 126 | 1 | 126 | 1,04E-75 | 256 | 100 | BAC0305\|pcoC\|sp\|Q47454\|PCOC_ECOLX |
| 18280_chromosome | pcoD | *Phytobacter diazotrophicus* | Pd-PT2 | MMEBJK_05286 | BAC0306\|pcoD\|sp\|Q47455\|PCOD_ECOLX | 100 | 309 | 0 | 0 | 1 | 309 | 1 | 309 | 0 | 612 | 100 | BAC0306\|pcoD\|sp\|Q47455\|PCOD_ECOLX |
| 18280_chromosome | pcoE | *Phytobacter diazotrophicus* | Pd-PT2 | MMEBJK_05289 | BAC0307\|pcoE\|sp\|Q47459\|PCOE_ECOLX | 90.972 | 144 | 13 | 0 | 1 | 144 | 1 | 144 | 1.94e-83 | 237 | 100 | BAC0307\|pcoE\|sp\|Q47459\|PCOE_ECOLX |
| 18280_chromosome | pcoR | *Phytobacter diazotrophicus* | Pd-PT2 | MMEBJK_05287 | BAC0308\|pcoR\|sp\|Q47456\|PCOR_ECOLX | 100 | 226 | 0 | 0 | 1 | 226 | 1 | 226 | 6,75E-153 | 457 | 100 | BAC0308\|pcoR\|sp\|Q47456\|PCOR_ECOLX |
| 18280_chromosome | pcoS | *Phytobacter diazotrophicus* | Pd-PT2 | MMEBJK_05288 | BAC0309\|pcoS\|sp\|Q47457\|PCOS_ECOLX | 98.712 | 466 | 6 | 0 | 1 | 466 | 1 | 466 | 0 | 945 | 100 | BAC0309\|pcoS\|sp\|Q47457\|PCOS_ECOLX |
| 18280_chromosome | phoB | *Phytobacter diazotrophicus* | Pd-PT2 | MMEBJK_01215 | BAC0530\|phoB\|tr\|C4X6T6\|C4X6T6_KLEPN | 90.991 | 222 | 20 | 0 | 1 | 222 | 15 | 236 | 3,26E-136 | 417 | 99 | BAC0530\|phoB\|tr\|C4X6T6\|C4X6T6_KLEPN |
| 18280_chromosome | phoR | *Phytobacter diazotrophicus* | Pd-PT2 | MMEBJK_01214 | BAC0531\|phoR\|tr\|C4X6T5\|C4X6T5_KLEPN | 81.59 | 478 | 87 | 1 | 1 | 477 | 5 | 482 | 0 | 827 | 99 | BAC0531\|phoR\|tr\|C4X6T5\|C4X6T5_KLEPN |
| 18280_chromosome | pitA | *Phytobacter diazotrophicus* | Pd-PT2 | MMEBJK_00699 | BAC0312\|pitA\|sp\|P0AFJ7\|PITA_ECOLI | 85.972 | 499 | 69 | 1 | 1 | 498 | 1 | 499 | 0 | 846 | 100 | BAC0312\|pitA\|sp\|P0AFJ7\|PITA_ECOLI |
| 18280_chromosome | pstA | *Phytobacter diazotrophicus* | Pd-PT2 | MMEBJK_00422 | BAC0315\|pstA\|sp\|P07654\|PSTA_ECOLI | 91.525 | 295 | 25 | 0 | 1 | 295 | 1 | 295 | 0 | 544 | 100 | BAC0315\|pstA\|sp\|P07654\|PSTA_ECOLI |
| 18280_chromosome | pstB | *Phytobacter diazotrophicus* | Pd-PT2 | MMEBJK_00423 | BAC0316\|pstB\|sp\|P0AAH0\|PSTB_ECOLI | 97.276 | 257 | 7 | 0 | 1 | 257 | 1 | 257 | 0 | 526 | 100 | BAC0316\|pstB\|sp\|P0AAH0\|PSTB_ECOLI |
| 18280_chromosome | pstC | *Phytobacter diazotrophicus* | Pd-PT2 | MMEBJK_00421 | BAC0317\|pstC\|sp\|P0AGH8\|PSTC_ECOLI | 94.984 | 319 | 16 | 0 | 1 | 319 | 1 | 319 | 0 | 594 | 100 | BAC0317\|pstC\|sp\|P0AGH8\|PSTC_ECOLI |
| 18280_chromosome | pstS | *Phytobacter diazotrophicus* | Pd-PT2 | MMEBJK_00420 | BAC0318\|pstS\|sp\|P0AG82\|PSTS_ECOLI | 87.861 | 346 | 42 | 0 | 1 | 346 | 1 | 346 | 0 | 602 | 100 | BAC0318\|pstS\|sp\|P0AG82\|PSTS_ECOLI |
| 18280_chromosome | rcnR/yohL | *Phytobacter diazotrophicus* | Pd-PT2 | MMEBJK_02975 | BAC0332\|rcnR/yohL\|sp\|P64530\|RCNR_ECO | 87.778 | 90 | 11 | 0 | 1 | 90 | 1 | 90 | 2,23E-39 | 161 | 100 | BAC0332\|rcnR/yohL\|sp\|P64530\|RCNR_ECOL |
| 18280_chromosome | robA | *Phytobacter diazotrophicus* | Pd-PT2 | MMEBJK_03202 | BAC0334\|robA\|sp\|P0ACI0\|ROB_ECOLI | 81.661 | 289 | 53 | 0 | 1 | 289 | 1 | 289 | 0 | 496 | 100 | BAC0334\|robA\|sp\|P0ACI0\|ROB_ECOLI |
| 18280_chromosome | rpoS | *Phytobacter diazotrophicus* | Pd-PT2 | MMEBJK_03563 | BAC0335\|rpoS\|sp\|P35540\|RPOS_SHIFL | 98.788 | 330 | 4 | 0 | 1 | 330 | 1 | 330 | 0 | 652 | 100 | BAC0335\|rpoS\|sp\|P35540\|RPOS_SHIFL |
| 18280_chromosome | silA | *Phytobacter diazotrophicus* | Pd-PT2 | MMEBJK_05276 | BAC0341\|silA\|sp\|Q9ZHC9\|SILA_SALTM | 99.237 | 1048 | 8 | 0 | 1 | 1048 | 1 | 1048 | 0 | 2106 | 100 | BAC0341\|silA\|sp\|Q9ZHC9\|SILA_SALTM |
| 18280_chromosome | silB | *Phytobacter diazotrophicus* | Pd-PT2 | MMEBJK_05275 | BAC0342\|silB\|sp\|Q9ZHD0\|SILB_SALTM | 96.977 | 430 | 13 | 0 | 1 | 430 | 1 | 430 | 0 | 862 | 100 | BAC0342\|silB\|sp\|Q9ZHD0\|SILB_SALTM |
| 18280_chromosome | silC | *Phytobacter diazotrophicus* | Pd-PT2 | MMEBJK_05273 | BAC0343\|silC\|sp\|Q9ZHD2\|SILC_SALTM | 99.349 | 461 | 3 | 0 | 1 | 461 | 1 | 461 | 0 | 931 | 100 | BAC0343\|silC\|sp\|Q9ZHD2\|SILC_SALTM |
| 18280_chromosome | silE | *Phytobacter diazotrophicus* | Pd-PT2 | MMEBJK_05270 | BAC0344\|silE\|sp\|Q9Z4N3\|SILE_SALTM | 92.308 | 143 | 11 | 0 | 1 | 143 | 1 | 143 | 6,07E-81 | 268 | 100 | BAC0344\|silE\|sp\|Q9Z4N3\|SILE_SALTM |
| 18280_chromosome | silF | *Phytobacter diazotrophicus* | Pd-PT2 | MMEBJK_05274 | tr\|R4WBT7\|R4WBT7_KLEPN | 99.145 | 117 | 1 | 0 | 1 | 117 | 1 | 117 | 1.41e-84 | 237 | 100 | tr\|R4WBT7\|R4WBT7_KLEPN |
| 18280_chromosome | silP | *Phytobacter diazotrophicus* | Pd-PT2 | MMEBJK_05278 | BAC0346\|silP\|sp\|Q9ZHC7\|SILP_SALTM | 96.324 | 816 | 27 | 2 | 1 | 815 | 11 | 824 | 0 | 1590 | 100 | BAC0346\|silP\|sp\|Q9ZHC7\|SILP_SALTM |
| 18280_chromosome | silR | *Phytobacter diazotrophicus* | Pd-PT2 | MMEBJK_05272 | BAC0347\|silR\|sp\|Q9ZHD3\|SILR_SALTM | 95.175 | 228 | 9 | 2 | 1 | 226 | 1 | 228 | 1,20E-138 | 424 | 100 | BAC0347\|silR\|sp\|Q9ZHD3\|SILR_SALTM |
| 18280_chromosome | silS | *Phytobacter diazotrophicus* | Pd-PT2 | MMEBJK_05271 | BAC0348\|silS\|sp\|Q9ZHD4\|SILS_SALTM | 93.737 | 495 | 27 | 3 | 1 | 491 | 1 | 495 | 0 | 932 | 100 | BAC0348\|silS\|sp\|Q9ZHD4\|SILS_SALTM |
| 18280_chromosome | smdA | *Phytobacter diazotrophicus* | Pd-PT2 | MMEBJK_03935 | BAC0353\|smdA\|tr\|A7VN01\|A7VN01_SERMA | 81.261 | 587 | 110 | 0 | 1 | 587 | 1 | 587 | 0 | 951 | 100 | BAC0353\|smdA\|tr\|A7VN01\|A7VN01_SERMA |
| 18280_chromosome | sodA | *Phytobacter diazotrophicus* | Pd-PT2 | MMEBJK_00324 | BAC0368\|sodA\|sp\|P00448\|SODM_ECOLI | 97.087 | 206 | 6 | 0 | 1 | 206 | 1 | 206 | 1,32E-136 | 417 | 100 | BAC0368\|sodA\|sp\|P00448\|SODM_ECOLI |
| 18280_chromosome | sodB | *Phytobacter diazotrophicus* | Pd-PT2 | MMEBJK_01442 | BAC0707\|sodB\|sp\|P0AGD3\|SODF_ECOLI | 90.674 | 193 | 18 | 0 | 1 | 193 | 1 | 193 | 2,05E-117 | 367 | 100 | BAC0707\|sodB\|sp\|P0AGD3\|SODF_ECOLI |
| 18280_chromosome | soxR | *Phytobacter diazotrophicus* | Pd-PT2 | MMEBJK_00040 | BAC0370\|soxR\|sp\|P0ACS2\|SOXR_ECOLI | 88.816 | 152 | 17 | 0 | 1 | 152 | 1 | 152 | 7,89E-86 | 281 | 100 | BAC0370\|soxR\|sp\|P0ACS2\|SOXR_ECOLI |
| 18280_chromosome | soxS | *Phytobacter diazotrophicus* | Pd-PT2 | MMEBJK_00041 | BAC0371\|soxS\|sp\|P0A9E2\|SOXS_ECOLI | 90.476 | 105 | 10 | 0 | 1 | 105 | 1 | 105 | 3.8e-69 | 197 | 98 | BAC0371\|soxS\|sp\|P0A9E2\|SOXS_ECOLI |
| 18280_chromosome | sugE | *Phytobacter diazotrophicus* | Pd-PT2 | MMEBJK_05012 | BAC0378\|sugE\|sp\|P69937\|SUGE_ECOLI | 87.5 | 104 | 13 | 0 | 1 | 104 | 1 | 104 | 3.32e-59 | 172 | 99 | BAC0378\|sugE\|sp\|P69937\|SUGE_ECOLI |
| 18280_chromosome | tolC | *Phytobacter diazotrophicus* | Pd-PT2 | MMEBJK_05114 | BAC0393\|tolC\|sp\|P02930\|TOLC_ECOLI | 86.57 | 484 | 61 | 2 | 1 | 480 | 1 | 484 | 0 | 823 | 99 | BAC0393\|tolC\|sp\|P02930\|TOLC_ECOLI |
| 18280_chromosome | ychH | *Phytobacter diazotrophicus* | Pd-PT2 | MMEBJK_04206 | BAC0434\|ychH\|sp\|P0AB49\|YCHH_ECOLI | 86.957 | 92 | 11 | 1 | 1 | 91 | 1 | 92 | 1,89E-30 | 139 | 100 | BAC0434\|ychH\|sp\|P0AB49\|YCHH_ECOLI |
| 18280_chromosome | yieF | *Phytobacter diazotrophicus* | Pd-PT2 | MMEBJK_00430 | BAC0541\|yieF\|sp\|P0AGE6\|YIEF_ECOLI | 86.631 | 187 | 25 | 0 | 1 | 187 | 1 | 187 | 2.62e-122 | 338 | 99 | BAC0541\|yieF\|sp\|P0AGE6\|YIEF_ECOLI |
| 18280_chromosome | zntR/yhdM | *Phytobacter diazotrophicus* | Pd-PT2 | MMEBJK_00918 | BAC0462\|zntR/yhdM\|sp\|P0ACS5\|ZNTR_EC | 86.861 | 137 | 18 | 0 | 1 | 137 | 1 | 137 | 9.85e-90 | 252 | 99 | BAC0462\|zntR/yhdM\|sp\|P0ACS5\|ZNTR_ECO |
| 18280_chromosome | zraR/hydH | *Phytobacter diazotrophicus* | Pd-PT2 | MMEBJK_00114 | BAC0467\|zraR/hydH\|sp\|P14375\|ZRAR_ECO | 83.521 | 443 | 71 | 1 | 1 | 443 | 1 | 441 | 0 | 746 | 100 | BAC0467\|zraR/hydH\|sp\|P14375\|ZRAR_ECOL |
| 18280_chromosome | zraR/hydH | *Phytobacter diazotrophicus* | Pd-PT2 | MMEBJK_02097 | BAC0467\|zraR/hydH\|sp\|P14375\|ZRAR_ECO | 87.5 | 8 | 1 | 0 | 6 | 13 | 320 | 327 | 6 | 18.1 | 93 | BAC0467\|zraR/hydH\|sp\|P14375\|ZRAR_ECOL |
| 18280_chromosome | zupT/ygiE | *Phytobacter diazotrophicus* | Pd-PT2 | MMEBJK_05118 | BAC0469\|zupT/ygiE\|sp\|P0A8H3\|ZUPT_ECO | 88.803 | 259 | 27 | 1 | 1 | 259 | 1 | 257 | 9,00E-142 | 431 | 100 | BAC0469\|zupT/ygiE\|sp\|P0A8H3\|ZUPT_ECOL |
| 18280_chromosome | zur/yjbK | *Phytobacter diazotrophicus* | Pd-PT2 | MMEBJK_00060 | BAC0470\|zur/yjbK\|sp\|P0AC51\|ZUR_ECOLI | 88.304 | 171 | 20 | 0 | 1 | 171 | 1 | 171 | 2.17e-114 | 317 | 100 | BAC0470\|zur/yjbK\|sp\|P0AC51\|ZUR_ECOLI |
| 18618_chromosome | acrA | *Phytobacter diazotrophicus* | Pd-PT7 | DEKLPN_04152 | BAC0005\|acrA\|sp\|P0AE06\|ACRA_ECOLI | 84.171 | 398 | 62 | 1 | 1 | 398 | 1 | 397 | 0 | 642 | 100 | BAC0005\|acrA\|sp\|P0AE06\|ACRA_ECOLI |
| 18618_chromosome | acrB | *Phytobacter diazotrophicus* | Pd-PT7 | DEKLPN_04153 | BAC0006\|acrB\|sp\|P31224\|ACRB_ECOLI | 89.323 | 1049 | 112 | 0 | 1 | 1049 | 1 | 1049 | 0 | 1909 | 100 | BAC0006\|acrB\|sp\|P31224\|ACRB_ECOLI |
| 18618_chromosome | acrD | *Phytobacter diazotrophicus* | Pd-PT7 | DEKLPN_01465 | BAC0563\|acrD\|tr\|Q8ZN77\|Q8ZN77_SALTY | 90.725 | 1035 | 96 | 0 | 1 | 1035 | 1 | 1035 | 0 | 1948 | 99 | BAC0563\|acrD\|tr\|Q8ZN77\|Q8ZN77_SALTY |
| 18618_chromosome | actP/yjcG | *Phytobacter diazotrophicus* | Pd-PT7 | DEKLPN_05024 | BAC0564\|actP/yjcG\|sp\|P32705\|ACTP_ECOL | 90.893 | 549 | 50 | 0 | 1 | 549 | 1 | 549 | 0 | 1010 | 100 | BAC0564\|actP/yjcG\|sp\|P32705\|ACTP_ECOLI |
| 18618_chromosome | arsC | *Phytobacter diazotrophicus* | Pd-PT7 | DEKLPN_02439 | BAC0584\|arsC\|sp\|O50595\|ARSC_ACIMA | 92.199 | 141 | 11 | 0 | 1 | 141 | 1 | 141 | 3,26E-80 | 269 | 100 | BAC0584\|arsC\|sp\|O50595\|ARSC_ACIMA |
| 18618_chromosome | baeR | *Phytobacter diazotrophicus* | Pd-PT7 | DEKLPN_01785 | BAC0039\|baeR\|sp\|P69228\|BAER_ECOLI | 93.333 | 240 | 16 | 0 | 1 | 240 | 1 | 240 | 2,21E-152 | 459 | 100 | BAC0039\|baeR\|sp\|P69228\|BAER_ECOLI |
| 18618_chromosome | bcr | *Phytobacter diazotrophicus* | Pd-PT7 | DEKLPN_01679 | BAC0041\|bcr\|sp\|P28246\|BCR_ECOLI | 85.859 | 396 | 56 | 0 | 1 | 396 | 1 | 396 | 0 | 662 | 99 | BAC0041\|bcr\|sp\|P28246\|BCR_ECOLI |
| 18618_chromosome | bhsA/ycfR/com | *Phytobacter diazotrophicus* | Pd-PT7 | DEKLPN_02086 | BAC0049\|bhsA/ycfR/comC\|sp\|P0AB40\|BHSA | 80 | 85 | 17 | 0 | 1 | 85 | 1 | 85 | 3,83E-31 | 140 | 100 | BAC0049\|bhsA/ycfR/comC\|sp\|P0AB40\|BHSA_ |
| 18618_chromosome | copA | *Phytobacter diazotrophicus* | Pd-PT7 | DEKLPN_04131 | BAC0725\|copA\|sp\|Q59385\|COPA_ECOLI | 84.892 | 834 | 125 | 1 | 1 | 833 | 1 | 834 | 0 | 1389 | 100 | BAC0725\|copA\|sp\|Q59385\|COPA_ECOLI |
| 18618_chromosome | corA | *Phytobacter diazotrophicus* | Pd-PT7 | DEKLPN_05197 | BAC0641\|corA\|sp\|P0A2R8\|CORA_SALTY | 95.253 | 316 | 15 | 0 | 1 | 316 | 1 | 316 | 0 | 616 | 100 | BAC0641\|corA\|sp\|P0A2R8\|CORA_SALTY |
| 18618_chromosome | corC | *Phytobacter diazotrophicus* | Pd-PT7 | DEKLPN_03869 | BAC0088\|corC\|sp\|P0A2L3\|CORC_SALTY | 93.836 | 292 | 17 | 1 | 1 | 291 | 1 | 292 | 0 | 529 | 100 | BAC0088\|corC\|sp\|P0A2L3\|CORC_SALTY |
| 18618_chromosome | corD | *Phytobacter diazotrophicus* | Pd-PT7 | DEKLPN_04614 | BAC0644\|corD\|sp\|Q56017\|APAG_SALTY | 85.6 | 125 | 18 | 0 | 1 | 125 | 1 | 125 | 1,25E-61 | 221 | 100 | BAC0644\|corD\|sp\|Q56017\|APAG_SALTY |
| 18618_chromosome | cpxA | *Phytobacter diazotrophicus* | Pd-PT7 | DEKLPN_05321 | BAC0532\|cpxA\|tr\|C4WZK5\|C4WZK5_KLEPN | 94.53 | 457 | 25 | 0 | 1 | 457 | 1 | 457 | 0 | 822 | 100 | BAC0532\|cpxA\|tr\|C4WZK5\|C4WZK5_KLEPN |
| 18618_chromosome | cpxR | *Phytobacter diazotrophicus* | Pd-PT7 | DEKLPN_05320 | BAC0533\|cpxR\|tr\|C4WZK6\|C4WZK6_KLEPN | 96.121 | 232 | 9 | 0 | 1 | 232 | 1 | 232 | 4.62e-155 | 425 | 100 | BAC0533\|cpxR\|tr\|C4WZK6\|C4WZK6_KLEPN |
| 18618_chromosome | cueR/ybbI | *Phytobacter diazotrophicus* | Pd-PT7 | DEKLPN_04130 | BAC0105\|cueR/ybbI\|sp\|P0A9G4\|CUER_EC | 84.328 | 134 | 21 | 0 | 1 | 134 | 1 | 134 | 2.71e-86 | 243 | 97 | BAC0105\|cueR/ybbI\|sp\|P0A9G4\|CUER_ECO |
| 18618_chromosome | cutA | *Phytobacter diazotrophicus* | Pd-PT7 | DEKLPN_04991 | BAC0113\|cutA\|sp\|P69488\|CUTA_ECOLI | 80.392 | 102 | 20 | 0 | 6 | 107 | 11 | 112 | 8.94e-61 | 177 | 95 | BAC0113\|cutA\|sp\|P69488\|CUTA_ECOLI |
| 18618_chromosome | cutE/lnt | *Phytobacter diazotrophicus* | Pd-PT7 | DEKLPN_03870 | BAC0115\|cutE/lnt\|sp\|P23930\|LNT_ECOLI | 83.203 | 512 | 86 | 0 | 1 | 512 | 1 | 512 | 0 | 882 | 100 | BAC0115\|cutE/lnt\|sp\|P23930\|LNT_ECOLI |
| 18618_chromosome | dsbA | *Phytobacter diazotrophicus* | Pd-PT7 | DEKLPN_05390 | BAC0136\|dsbA\|sp\|P0AEG4\|DSBA_ECOLI | 80.769 | 208 | 39 | 1 | 1 | 207 | 1 | 208 | 3,51E-114 | 360 | 100 | BAC0136\|dsbA\|sp\|P0AEG4\|DSBA_ECOLI |
| 18618_chromosome | dsbB | *Phytobacter diazotrophicus* | Pd-PT7 | DEKLPN_03320 | BAC0137\|dsbB\|sp\|P0A6M2\|DSBB_ECOLI | 82.955 | 176 | 30 | 0 | 1 | 176 | 1 | 176 | 1.18e-112 | 313 | 100 | BAC0137\|dsbB\|sp\|P0A6M2\|DSBB_ECOLI |
| 18618_chromosome | dsbC | *Phytobacter diazotrophicus* | Pd-PT7 | DEKLPN_00967 | BAC0138\|dsbC\|sp\|P0AEG6\|DSBC_ECOLI | 82.278 | 237 | 41 | 1 | 1 | 237 | 1 | 236 | 5,42E-135 | 412 | 100 | BAC0138\|dsbC\|sp\|P0AEG6\|DSBC_ECOLI |
| 18618_chromosome | emmdR | *Phytobacter diazotrophicus* | Pd-PT7 | DEKLPN_01924 | BAC0146\|emmdR\|tr\|D5CJ69\|D5CJ69_ENTC | 89.76 | 459 | 47 | 0 | 1 | 459 | 1 | 459 | 0 | 827 | 99 | BAC0146\|emmdR\|tr\|D5CJ69\|D5CJ69_ENTCC |
| 18618_chromosome | emrA | *Phytobacter diazotrophicus* | Pd-PT7 | DEKLPN_01259 | BAC0147\|emrA\|sp\|P27303\|EMRA_ECOLI | 83.077 | 390 | 66 | 0 | 1 | 390 | 1 | 390 | 0 | 659 | 100 | BAC0147\|emrA\|sp\|P27303\|EMRA_ECOLI |
| 18618_chromosome | emrB | *Phytobacter diazotrophicus* | Pd-PT7 | DEKLPN_01258 | BAC0148\|emrB\|sp\|P0AEJ0\|EMRB_ECOLI | 93.825 | 502 | 31 | 0 | 1 | 502 | 1 | 502 | 0 | 938 | 98 | BAC0148\|emrB\|sp\|P0AEJ0\|EMRB_ECOLI |
| 18618_chromosome | emrD | *Phytobacter diazotrophicus* | Pd-PT7 | DEKLPN_00027 | BAC0149\|emrD\|sp\|P31442\|EMRD_ECOLI | 82.564 | 390 | 68 | 0 | 1 | 390 | 1 | 390 | 0 | 567 | 94 | BAC0149\|emrD\|sp\|P31442\|EMRD_ECOLI |
| 18618_chromosome | emrR | *Phytobacter diazotrophicus* | Pd-PT7 | DEKLPN_01260 | BAC0559\|emrR\|sp\|P0ACR9\|MPRA_ECOLI | 91.429 | 175 | 15 | 0 | 1 | 175 | 1 | 175 | 1,52E-105 | 335 | 99 | BAC0559\|emrR\|sp\|P0ACR9\|MPRA_ECOLI |
| 18618_chromosome | fabI | *Phytobacter diazotrophicus* | Pd-PT7 | DEKLPN_02895 | BAC0156\|fabI\|sp\|P0AEK4\|FABI_ECOLI | 93.893 | 262 | 16 | 0 | 1 | 262 | 1 | 262 | 0 | 510 | 100 | BAC0156\|fabI\|sp\|P0AEK4\|FABI_ECOLI |
| 18618_chromosome | fieF/yiip | *Phytobacter diazotrophicus* | Pd-PT7 | DEKLPN_05318 | BAC0167\|fieF/yiip\|sp\|P69380\|FIEF_ECOLI | 88.356 | 292 | 34 | 0 | 1 | 292 | 1 | 292 | 0 | 516 | 99 | BAC0167\|fieF/yiip\|sp\|P69380\|FIEF_ECOLI |
| 18618_chromosome | glpF | *Phytobacter diazotrophicus* | Pd-PT7 | DEKLPN_05304 | BAC0181\|glpF\|sp\|P0AER0\|GLPF_ECOLI | 89.362 | 282 | 29 | 1 | 1 | 282 | 1 | 281 | 0 | 515 | 100 | BAC0181\|glpF\|sp\|P0AER0\|GLPF_ECOLI |
| 18618_chromosome | ibpA | *Phytobacter diazotrophicus* | Pd-PT7 | DEKLPN_00017 | BAC0194\|ibpA\|sp\|P0C054\|IBPA_ECOLI | 94.161 | 137 | 8 | 0 | 1 | 137 | 1 | 137 | 9,34E-80 | 265 | 100 | BAC0194\|ibpA\|sp\|P0C054\|IBPA_ECOLI |
| 18618_chromosome | ibpB | *Phytobacter diazotrophicus* | Pd-PT7 | DEKLPN_00018 | BAC0195\|ibpB\|sp\|P0C058\|IBPB_ECOLI | 80.986 | 142 | 27 | 0 | 1 | 142 | 1 | 142 | 2,54E-70 | 244 | 100 | BAC0195\|ibpB\|sp\|P0C058\|IBPB_ECOLI |
| 18618_chromosome | iclR | *Phytobacter diazotrophicus* | Pd-PT7 | DEKLPN_05095 | BAC0196\|iclR\|sp\|P16528\|ICLR_ECOLI | 87.591 | 274 | 34 | 0 | 1 | 274 | 1 | 274 | 0 | 497 | 99 | BAC0196\|iclR\|sp\|P16528\|ICLR_ECOLI |
| 18618_chromosome | kexD | *Phytobacter diazotrophicus* | Pd-PT7 | DEKLPN_02356 | BAC0492\|kexD\|tr\|A6TA71\|A6TA71_KLEP7 | 86.21 | 1037 | 143 | 0 | 1 | 1037 | 1 | 1037 | 0 | 1841 | 99 | BAC0492\|kexD\|tr\|A6TA71\|A6TA71_KLEP7 |
| 18618_chromosome | kpnE | *Phytobacter diazotrophicus* | Pd-PT7 | DEKLPN_02458 | BAC0476\|kpnE\|tr\|C4X7Z3\|C4X7Z3_KLEPN | 81.667 | 120 | 22 | 0 | 1 | 120 | 1 | 120 | 1.63e-65 | 189 | 100 | BAC0476\|kpnE\|tr\|C4X7Z3\|C4X7Z3_KLEPN |
| 18618_chromosome | kpnF | *Phytobacter diazotrophicus* | Pd-PT7 | DEKLPN_02459 | BAC0477\|kpnF\|tr\|C4X7Z4\|C4X7Z4_KLEPN | 83.486 | 109 | 18 | 0 | 1 | 109 | 1 | 109 | 6.4e-63 | 182 | 100 | BAC0477\|kpnF\|tr\|C4X7Z4\|C4X7Z4_KLEPN |
| 18618_chromosome | kpnO | *Phytobacter diazotrophicus* | Pd-PT7 | DEKLPN_01661 | BAC0529\|kpnO\|tr\|C4XBC3\|C4XBC3_KLEPN | 82.667 | 375 | 53 | 3 | 1 | 373 | 1 | 365 | 0 | 607 | 100 | BAC0529\|kpnO\|tr\|C4XBC3\|C4XBC3_KLEPN |
| 18618_chromosome | marA | *Phytobacter diazotrophicus* | Pd-PT7 | DEKLPN_02597 | BAC0560\|marA\|sp\|P0ACH5\|MARA_ECOLI | 92.126 | 127 | 10 | 0 | 1 | 127 | 1 | 127 | 2,63E-71 | 245 | 100 | BAC0560\|marA\|sp\|P0ACH5\|MARA_ECOLI |
| 18618_chromosome | marR | *Phytobacter diazotrophicus* | Pd-PT7 | DEKLPN_02598 | BAC0561\|marR\|sp\|P27245\|MARR_ECOLI | 87.5 | 144 | 18 | 0 | 11 | 154 | 1 | 144 | 5,68E-79 | 266 | 94 | BAC0561\|marR\|sp\|P27245\|MARR_ECOLI |
| 18618_chromosome | mdfA/cmr | *Phytobacter diazotrophicus* | Pd-PT7 | DEKLPN_03681 | BAC0208\|mdfA/cmr\|sp\|P0AEY8\|MDFA_ECO | 87.286 | 409 | 52 | 0 | 1 | 409 | 1 | 409 | 0 | 716 | 99 | BAC0208\|mdfA/cmr\|sp\|P0AEY8\|MDFA_ECOL |
| 18618_chromosome | mdtB/yegN | *Phytobacter diazotrophicus* | Pd-PT7 | DEKLPN_01789 | BAC0211\|mdtB/yegN\|sp\|P76398\|MDTB_EC | 90.096 | 1040 | 103 | 0 | 1 | 1040 | 1 | 1040 | 0 | 1837 | 100 | BAC0211\|mdtB/yegN\|sp\|P76398\|MDTB_ECO |
| 18618_chromosome | mdtC/yegO | *Phytobacter diazotrophicus* | Pd-PT7 | DEKLPN_01788 | BAC0212\|mdtC/yegO\|sp\|P76399\|MDTC_EC | 89.463 | 1025 | 108 | 0 | 1 | 1025 | 1 | 1025 | 0 | 1817 | 100 | BAC0212\|mdtC/yegO\|sp\|P76399\|MDTC_ECO |
| 18618_chromosome | mdtG/yceE | *Phytobacter diazotrophicus* | Pd-PT7 | DEKLPN_02025 | BAC0215\|mdtG/yceE\|sp\|P25744\|MDTG_EC | 83.168 | 404 | 68 | 0 | 2 | 405 | 5 | 408 | 0 | 660 | 99 | BAC0215\|mdtG/yceE\|sp\|P25744\|MDTG_ECO |
| 18618_chromosome | mdtK/ydhE | *Phytobacter diazotrophicus* | Pd-PT7 | DEKLPN_02253 | BAC0218\|mdtK/ydhE\|sp\|P37340\|MDTK_EC | 89.278 | 457 | 49 | 0 | 1 | 457 | 1 | 457 | 0 | 814 | 100 | BAC0218\|mdtK/ydhE\|sp\|P37340\|MDTK_ECO |
| 18618_chromosome | mgtA | *Phytobacter diazotrophicus* | Pd-PT7 | DEKLPN_04857 | BAC0087\|mgtA\|sp\|P0ABB8\|ATMA_ECOLI | 85.017 | 901 | 132 | 1 | 34 | 934 | 1 | 898 | 0 | 1595 | 96 | BAC0087\|mgtA\|sp\|P0ABB8\|ATMA_ECOLI |
| 18618_chromosome | mntH/yfeP | *Phytobacter diazotrophicus* | Pd-PT7 | DEKLPN_01506 | BAC0251\|mntH/yfeP\|sp\|P0A769\|MNTH_EC | 90.291 | 412 | 40 | 0 | 1 | 412 | 1 | 412 | 0 | 731 | 100 | BAC0251\|mntH/yfeP\|sp\|P0A769\|MNTH_ECO |

| | | | | | | | | | | | | | | | | | | |
|---|---|---|---|---|---|---|---|---|---|---|---|---|---|---|---|---|---|---|
| 18618_chromosome | mntP/yebN | *Phytobacter diazotrophicus* | Pd-PT7 | | DEKLPN_03345 | BAC0252\|mntP/yebN\|sp\|P76264\|MNTP_EC | 82.258 | 186 | 33 | 0 | 1 | 186 | 1 | 186 | 4.92e-113 | 315 | 99 | BAC0252\|mntP/yebN\|sp\|P76264\|MNTP_ECO |
| 18618_chromosome | mntR | *Phytobacter diazotrophicus* | Pd-PT7 | | DEKLPN_03729 | BAC0253\|mntR\|sp\|P0A9F1\|MNTR_ECOLI | 89.542 | 153 | 15 | 1 | 1 | 152 | 1 | 153 | 6,73E-81 | 269 | 97 | BAC0253\|mntR\|sp\|P0A9F1\|MNTR_ECOLI |
| 18618_chromosome | modA | *Phytobacter diazotrophicus* | Pd-PT7 | | DEKLPN_03786 | BAC0609\|modA\|sp\|P37329\|MODA_ECOLI | 83.137 | 255 | 43 | 0 | 1 | 255 | 1 | 255 | 2,56E-143 | 438 | 99 | BAC0609\|modA\|sp\|P37329\|MODA_ECOLI |
| 18618_chromosome | modB | *Phytobacter diazotrophicus* | Pd-PT7 | | DEKLPN_03785 | BAC0610\|modB\|sp\|P0AF01\|MODB_ECOLI | 91.703 | 229 | 19 | 0 | 1 | 229 | 1 | 229 | 1.23e-140 | 388 | 100 | BAC0610\|modB\|sp\|P0AF01\|MODB_ECOLI |
| 18618_chromosome | modC | *Phytobacter diazotrophicus* | Pd-PT7 | | DEKLPN_03784 | BAC0611\|modC\|sp\|P09833\|MODC_ECOLI | 85.795 | 352 | 50 | 0 | 1 | 352 | 1 | 352 | 0 | 582 | 100 | BAC0611\|modC\|sp\|P09833\|MODC_ECOLI |
| 18618_chromosome | modE | *Phytobacter diazotrophicus* | Pd-PT7 | | DEKLPN_03789 | BAC0608\|modE\|sp\|P0A9G8\|MODE_ECOLI | 82.443 | 262 | 46 | 0 | 1 | 262 | 1 | 262 | 1.04e-141 | 394 | 100 | BAC0608\|modE\|sp\|P0A9G8\|MODE_ECOLI |
| 18618_chromosome | nfsA | *Phytobacter diazotrophicus* | Pd-PT7 | | DEKLPN_03665 | BAC0540\|nfsA\|sp\|P17117\|NFSA_ECOLI | 82.083 | 240 | 43 | 0 | 1 | 240 | 1 | 240 | 4,60E-129 | 400 | 100 | BAC0540\|nfsA\|sp\|P17117\|NFSA_ECOLI |
| 18618_chromosome | nikA | *Phytobacter diazotrophicus* | Pd-PT7 | | DEKLPN_00309 | BAC0270\|nikA\|sp\|P33590\|NIKA_ECOLI | 80.497 | 523 | 102 | 0 | 1 | 523 | 2 | 524 | 0 | 893 | 100 | BAC0270\|nikA\|sp\|P33590\|NIKA_ECOLI |
| 18618_chromosome | nikB | *Phytobacter diazotrophicus* | Pd-PT7 | | DEKLPN_00308 | BAC0271\|nikB\|sp\|P33591\|NIKB_ECOLI | 83.439 | 314 | 52 | 0 | 1 | 314 | 1 | 314 | 0 | 544 | 100 | BAC0271\|nikB\|sp\|P33591\|NIKB_ECOLI |
| 18618_chromosome | nikC | *Phytobacter diazotrophicus* | Pd-PT7 | | DEKLPN_00307 | BAC0272\|nikC\|sp\|P0AFA9\|NIKC_ECOLI | 84.477 | 277 | 43 | 0 | 1 | 277 | 1 | 277 | 5.59e-163 | 449 | 100 | BAC0272\|nikC\|sp\|P0AFA9\|NIKC_ECOLI |
| 18618_chromosome | nikR | *Phytobacter diazotrophicus* | Pd-PT7 | | DEKLPN_00304 | BAC0275\|nikR\|sp\|P0A6Z6\|NIKR_ECOLI | 81.818 | 132 | 24 | 0 | 1 | 132 | 1 | 132 | 3.7e-67 | 195 | 89 | BAC0275\|nikR\|sp\|P0A6Z6\|NIKR_ECOLI |
| 18618_chromosome | oqxA | *Phytobacter diazotrophicus* | Pd-PT7 | | DEKLPN_03189 | BAC0294\|oqxA\|tr\|Q69HW3\|Q69HW3_ECOL | 90.537 | 391 | 37 | 0 | 1 | 391 | 1 | 391 | 0 | 683 | 100 | BAC0294\|oqxA\|tr\|Q69HW3\|Q69HW3_ECOLX |
| 18618_chromosome | oqxB | *Phytobacter diazotrophicus* | Pd-PT7 | | DEKLPN_03190 | BAC0295\|oqxB\|tr\|Q69HW2\|Q69HW2_ECOL | 96.952 | 1050 | 32 | 0 | 1 | 1050 | 1 | 1050 | 0 | 2056 | 100 | BAC0295\|oqxB\|tr\|Q69HW2\|Q69HW2_ECOLX |
| 18618_chromosome | ostA/lptD | *Phytobacter diazotrophicus* | Pd-PT7 | | DEKLPN_04610 | BAC0296\|ostA/lptD\|sp\|P31554\|LPTD_ECOL | 81.401 | 785 | 141 | 4 | 9 | 789 | 1 | 784 | 0 | 1352 | 99 | BAC0296\|ostA/lptD\|sp\|P31554\|LPTD_ECOLI |
| 18618_chromosome | oxyRkp | *Phytobacter diazotrophicus* | Pd-PT7 | | DEKLPN_05265 | BAC0536\|oxyRkp\|tr\|C4WZN6\|C4WZN6_KLE | 97.705 | 305 | 7 | 0 | 1 | 305 | 1 | 305 | 0 | 611 | 100 | BAC0536\|oxyRkp\|tr\|C4WZN6\|C4WZN6_KLE |
| 18618_chromosome | phoB | *Phytobacter diazotrophicus* | Pd-PT7 | | DEKLPN_02104 | BAC0530\|phoB\|tr\|C4X6T6\|C4X6T6_KLEPN | 91.441 | 222 | 19 | 0 | 1 | 222 | 15 | 236 | 1,27E-136 | 419 | 99 | BAC0530\|phoB\|tr\|C4X6T6\|C4X6T6_KLEPN |
| 18618_chromosome | phoR | *Phytobacter diazotrophicus* | Pd-PT7 | | DEKLPN_02103 | BAC0531\|phoR\|tr\|C4X6T5\|C4X6T5_KLEPN | 81.59 | 478 | 87 | 1 | 1 | 477 | 5 | 482 | 0 | 827 | 99 | BAC0531\|phoR\|tr\|C4X6T5\|C4X6T5_KLEPN |
| 18618_chromosome | pitA | *Phytobacter diazotrophicus* | Pd-PT7 | | DEKLPN_00267 | BAC0312\|pitA\|sp\|P0AFJ7\|PITA_ECOLI | 86.172 | 499 | 68 | 1 | 1 | 498 | 1 | 499 | 0 | 848 | 100 | BAC0312\|pitA\|sp\|P0AFJ7\|PITA_ECOLI |
| 18618_chromosome | pstA | *Phytobacter diazotrophicus* | Pd-PT7 | | DEKLPN_05431 | BAC0315\|pstA\|sp\|P07654\|PSTA_ECOLI | 91.525 | 295 | 25 | 0 | 1 | 295 | 1 | 295 | 0 | 544 | 100 | BAC0315\|pstA\|sp\|P07654\|PSTA_ECOLI |
| 18618_chromosome | pstB | *Phytobacter diazotrophicus* | Pd-PT7 | | DEKLPN_05432 | BAC0316\|pstB\|sp\|P0AAH0\|PSTB_ECOLI | 97.276 | 257 | 7 | 0 | 1 | 257 | 1 | 257 | 0 | 526 | 100 | BAC0316\|pstB\|sp\|P0AAH0\|PSTB_ECOLI |
| 18618_chromosome | pstC | *Phytobacter diazotrophicus* | Pd-PT7 | | DEKLPN_05430 | BAC0317\|pstC\|sp\|P0AGH8\|PSTC_ECOLI | 94.984 | 319 | 16 | 0 | 1 | 319 | 1 | 319 | 0 | 594 | 100 | BAC0317\|pstC\|sp\|P0AGH8\|PSTC_ECOLI |
| 18618_chromosome | pstS | *Phytobacter diazotrophicus* | Pd-PT7 | | DEKLPN_05429 | BAC0318\|pstS\|sp\|P0AG82\|PSTS_ECOLI | 87.861 | 346 | 42 | 0 | 1 | 346 | 1 | 346 | 0 | 602 | 100 | BAC0318\|pstS\|sp\|P0AG82\|PSTS_ECOLI |
| 18618_chromosome | rcnR/yohL | *Phytobacter diazotrophicus* | Pd-PT7 | | DEKLPN_01384 | BAC0332\|rcnR/yohL\|sp\|P64530\|RCNR_EC | 87.778 | 90 | 11 | 0 | 1 | 90 | 1 | 90 | 2,23E-39 | 161 | 100 | BAC0332\|rcnR/yohL\|sp\|P64530\|RCNR_ECOL |
| 18618_chromosome | robA | *Phytobacter diazotrophicus* | Pd-PT7 | | DEKLPN_04679 | BAC0334\|robA\|sp\|P0ACI0\|ROB_ECOLI | 81.661 | 289 | 53 | 0 | 1 | 289 | 1 | 289 | 0 | 496 | 100 | BAC0334\|robA\|sp\|P0ACI0\|ROB_ECOLI |
| 18618_chromosome | rpoS | *Phytobacter diazotrophicus* | Pd-PT7 | | DEKLPN_01120 | BAC0335\|rpoS\|sp\|P35540\|RPOS_SHIFL | 98.788 | 330 | 4 | 0 | 1 | 330 | 1 | 330 | 0 | 652 | 100 | BAC0335\|rpoS\|sp\|P35540\|RPOS_SHIFL |
| 18618_chromosome | smdA | *Phytobacter diazotrophicus* | Pd-PT7 | | DEKLPN_04184 | BAC0353\|smdA\|tr\|A7VN01\|A7VN01_SERMA | 81.261 | 587 | 110 | 0 | 1 | 587 | 1 | 587 | 0 | 951 | 100 | BAC0353\|smdA\|tr\|A7VN01\|A7VN01_SERMA |
| 18618_chromosome | sodA | *Phytobacter diazotrophicus* | Pd-PT7 | | DEKLPN_05325 | BAC0368\|sodA\|sp\|P00448\|SODM_ECOLI | 97.087 | 206 | 6 | 0 | 1 | 206 | 1 | 206 | 1,32E-136 | 417 | 100 | BAC0368\|sodA\|sp\|P00448\|SODM_ECOLI |
| 18618_chromosome | sodB | *Phytobacter diazotrophicus* | Pd-PT7 | | DEKLPN_02263 | BAC0707\|sodB\|sp\|P0AGD3\|SODF_ECOLI | 90.155 | 193 | 19 | 0 | 1 | 193 | 1 | 193 | 7.39e-133 | 365 | 100 | BAC0707\|sodB\|sp\|P0AGD3\|SODF_ECOLI |
| 18618_chromosome | soxR | *Phytobacter diazotrophicus* | Pd-PT7 | | DEKLPN_05035 | BAC0370\|soxR\|sp\|P0ACS2\|SOXR_ECOLI | 88.816 | 152 | 17 | 0 | 1 | 152 | 1 | 152 | 7,89E-86 | 281 | 100 | BAC0370\|soxR\|sp\|P0ACS2\|SOXR_ECOLI |
| 18618_chromosome | soxS | *Phytobacter diazotrophicus* | Pd-PT7 | | DEKLPN_05036 | BAC0371\|soxS\|sp\|P0A9E2\|SOXS_ECOLI | 90.476 | 105 | 10 | 0 | 1 | 105 | 1 | 105 | 3.8e-69 | 197 | 98 | BAC0371\|soxS\|sp\|P0A9E2\|SOXS_ECOLI |
| 18618_chromosome | sugE | *Phytobacter diazotrophicus* | Pd-PT7 | | DEKLPN_04976 | BAC0378\|sugE\|sp\|P69937\|SUGE_ECOLI | 87.5 | 104 | 13 | 0 | 1 | 104 | 1 | 104 | 3.32e-59 | 172 | 99 | BAC0378\|sugE\|sp\|P69937\|SUGE_ECOLI |
| 18618_chromosome | tolC | *Phytobacter diazotrophicus* | Pd-PT7 | | DEKLPN_00787 | BAC0393\|tolC\|sp\|P02930\|TOLC_ECOLI | 86.57 | 484 | 61 | 2 | 1 | 480 | 1 | 484 | 0 | 825 | 99 | BAC0393\|tolC\|sp\|P02930\|TOLC_ECOLI |
| 18618_chromosome | ychH | *Phytobacter diazotrophicus* | Pd-PT7 | | DEKLPN_02995 | BAC0434\|ychH\|sp\|P0AB49\|YCHH_ECOLI | 86.957 | 92 | 11 | 1 | 1 | 91 | 1 | 92 | 1,89E-30 | 139 | 100 | BAC0434\|ychH\|sp\|P0AB49\|YCHH_ECOLI |
| 18618_chromosome | yieF | *Phytobacter diazotrophicus* | Pd-PT7 | | DEKLPN_05439 | BAC0541\|yieF\|sp\|P0AGE6\|YIEF_ECOLI | 86.631 | 187 | 25 | 0 | 1 | 187 | 1 | 187 | 2.62e-122 | 338 | 99 | BAC0541\|yieF\|sp\|P0AGE6\|YIEF_ECOLI |
| 18618_chromosome | zntR/yhdM | *Phytobacter diazotrophicus* | Pd-PT7 | | DEKLPN_00480 | BAC0462\|zntR/yhdM\|sp\|P0ACS5\|ZNTR_EC | 86.861 | 137 | 18 | 0 | 1 | 137 | 1 | 137 | 9.85e-90 | 252 | 99 | BAC0462\|zntR/yhdM\|sp\|P0ACS5\|ZNTR_ECO |
| 18618_chromosome | znuB/yebI | *Phytobacter diazotrophicus* | Pd-PT7 | | DEKLPN_03390 | BAC0464\|znuB/yebI\|sp\|P39832\|ZNUB_ECO | 93.87 | 261 | 16 | 0 | 1 | 261 | 1 | 261 | 3,38E-160 | 481 | 100 | BAC0464\|znuB/yebI\|sp\|P39832\|ZNUB_ECOL |
| 18618_chromosome | znuC/yebM | *Phytobacter diazotrophicus* | Pd-PT7 | | DEKLPN_03389 | BAC0465\|znuC/yebM\|sp\|P0A9X1\|ZNUC_EC | 88.4 | 250 | 29 | 0 | 1 | 250 | 1 | 250 | 5,21E-150 | 452 | 99 | BAC0465\|znuC/yebM\|sp\|P0A9X1\|ZNUC_EC |
| 18618_chromosome | zraR/hydH | *Phytobacter diazotrophicus* | Pd-PT7 | | DEKLPN_05110 | BAC0467\|zraR/hydH\|sp\|P14375\|ZRAR_EC | 83.521 | 443 | 71 | 1 | 1 | 443 | 1 | 441 | 0 | 746 | 100 | BAC0467\|zraR/hydH\|sp\|P14375\|ZRAR_ECOL |
| 18618_chromosome | zupT/ygiE | *Phytobacter diazotrophicus* | Pd-PT7 | | DEKLPN_00783 | BAC0469\|zupT/ygiE\|sp\|P0A8H3\|ZUPT_ECO | 88.803 | 259 | 27 | 1 | 1 | 259 | 1 | 257 | 9,00E-142 | 431 | 100 | BAC0469\|zupT/ygiE\|sp\|P0A8H3\|ZUPT_ECOL |
| 18618_chromosome | zur/yjbK | *Phytobacter diazotrophicus* | Pd-PT7 | | DEKLPN_05056 | BAC0470\|zur/yjbK\|sp\|P0AC51\|ZUR_ECOLI | 88.304 | 171 | 20 | 0 | 1 | 171 | 1 | 171 | 2.17e-114 | 317 | 100 | BAC0470\|zur/yjbK\|sp\|P0AC51\|ZUR_ECOLI |
| 18618_plasmid_AA831_1 | arsA | *Phytobacter diazotrophicus* | Pd-PT7 | 2 | KMIJBH_0165 | BAC0030\|arsA\|sp\|P52145\|ARSA2_ECOLX | 99.142 | 583 | 5 | 0 | 1 | 583 | 1 | 583 | 0 | 1181 | 100 | BAC0030\|arsA\|sp\|P52145\|ARSA2_ECOLX |
| 18618_plasmid_AA831_1 | arsB | *Phytobacter diazotrophicus* | Pd-PT7 | 2 | KMIJBH_0164 | BAC0576\|arsB\|sp\|P52146\|ARSB2_ECOLX | 99.534 | 429 | 2 | 0 | 1 | 429 | 1 | 429 | 0 | 822 | 100 | BAC0576\|arsB\|sp\|P52146\|ARSB2_ECOLX |
| 18618_plasmid_AA831_1 | arsC | *Phytobacter diazotrophicus* | Pd-PT7 | 2 | KMIJBH_0163 | BAC0583\|arsC\|sp\|P52147\|ARSC2_ECOLX | 99.291 | 141 | 1 | 0 | 1 | 141 | 1 | 141 | 1.43e-102 | 285 | 100 | BAC0583\|arsC\|sp\|P52147\|ARSC2_ECOLX |
| 18618_plasmid_AA831_1 | arsD | *Phytobacter diazotrophicus* | Pd-PT7 | 2 | KMIJBH_0166 | BAC0587\|arsD\|sp\|P52148\|ARSD2_ECOLX | 98.333 | 120 | 2 | 0 | 1 | 120 | 1 | 120 | 1,76E-71 | 245 | 100 | BAC0587\|arsD\|sp\|P52148\|ARSD2_ECOLX |
| 18618_plasmid_AA831_1 | arsR | *Phytobacter diazotrophicus* | Pd-PT7 | 2 | KMIJBH_0167 | BAC0591\|arsR\|sp\|P52144\|ARSR2_ECOLX | 100 | 117 | 0 | 0 | 1 | 117 | 1 | 117 | 2.09e-84 | 237 | 100 | BAC0591\|arsR\|sp\|P52144\|ARSR2_ECOLX |
| 18618_plasmid_AA831_1 | chrA | *Phytobacter diazotrophicus* | Pd-PT7 | 2 | KMIJBH_0119 | tr\|A0ABN6LZT4\|A0ABN6LZT4_9ENTR | 100 | 459 | 0 | 0 | 1 | 459 | 1 | 459 | 0 | 901 | 100 | tr\|A0ABN6LZT4\|A0ABN6LZT4_9ENTR |
| 18618_plasmid_AA831_1 | chrB | *Phytobacter diazotrophicus* | Pd-PT7 | 2 | KMIJBH_0118 | tr\|A0ABN6LZX9\|A0ABN6LZX9_9ENTR | 100 | 325 | 0 | 0 | 1 | 325 | 1 | 325 | 0 | 665 | 100 | tr\|A0ABN6LZX9\|A0ABN6LZX9_9ENTR |
| 18618_plasmid_AA831_1 | ncrA | *Phytobacter diazotrophicus* | Pd-PT7 | 2 | KMIJBH_0114 | BAC0263\|ncrA\|tr\|Q06VT3\|Q06VT3_9BACT | 100 | 432 | 0 | 0 | 1 | 432 | 1 | 432 | 0 | 865 | 100 | BAC0263\|ncrA\|tr\|Q06VT3\|Q06VT3_9BACT |
| 18618_plasmid_AA831_1 | ncrB | *Phytobacter diazotrophicus* | Pd-PT7 | 2 | KMIJBH_0113 | BAC0264\|ncrB\|tr\|Q06VT2\|Q06VT2_9BACT | 100 | 89 | 0 | 0 | 1 | 89 | 1 | 89 | 1.15e-61 | 177 | 100 | BAC0264\|ncrB\|tr\|Q06VT2\|Q06VT2_9BACT |
| 18618_plasmid_AA831_1 | ncrC | *Phytobacter diazotrophicus* | Pd-PT7 | 2 | KMIJBH_0112 | BAC0265\|ncrC\|tr\|D5CKG5\|D5CKG5_ENTCC | 100 | 376 | 0 | 0 | 1 | 376 | 1 | 376 | 0 | 768 | 100 | BAC0265\|ncrC\|tr\|D5CKG5\|D5CKG5_ENTCC |
| 18618_plasmid_AA831_1 | ncrY | *Phytobacter diazotrophicus* | Pd-PT7 | 2 | KMIJBH_0111 | BAC0266\|ncrY\|tr\|Q06VT0\|Q06VT0_9BACT | 100 | 136 | 0 | 0 | 1 | 136 | 5 | 140 | 1,67E-85 | 282 | 100 | BAC0266\|ncrY\|tr\|Q06VT0\|Q06VT0_9BACT |
| 18618_plasmid_AA831_1 | pcoA | *Phytobacter diazotrophicus* | Pd-PT7 | 2 | KMIJBH_0058 | BAC0303\|pcoA\|sp\|Q47452\|PCOA_ECOLX | 100 | 605 | 0 | 0 | 1 | 605 | 1 | 605 | 0 | 1255 | 100 | BAC0303\|pcoA\|sp\|Q47452\|PCOA_ECOLX |
| 18618_plasmid_AA831_1 | pcoB | *Phytobacter diazotrophicus* | Pd-PT7 | 2 | KMIJBH_0057 | BAC0304\|pcoB\|sp\|Q47453\|PCOB_ECOLX | 99.662 | 296 | 1 | 0 | 3 | 298 | 1 | 296 | 0 | 608 | 99 | BAC0304\|pcoB\|sp\|Q47453\|PCOB_ECOLX |
| 18618_plasmid_AA831_1 | pcoC | *Phytobacter diazotrophicus* | Pd-PT7 | 2 | KMIJBH_0056 | BAC0305\|pcoC\|sp\|Q47454\|PCOC_ECOLX | 100 | 126 | 0 | 0 | 1 | 126 | 1 | 126 | 1,04E-75 | 256 | 100 | BAC0305\|pcoC\|sp\|Q47454\|PCOC_ECOLX |
| 18618_plasmid_AA831_1 | pcoD | *Phytobacter diazotrophicus* | Pd-PT7 | 2 | KMIJBH_0055 | BAC0306\|pcoD\|sp\|Q47455\|PCOD_ECOLX | 100 | 309 | 0 | 0 | 1 | 309 | 1 | 309 | 0 | 612 | 100 | BAC0306\|pcoD\|sp\|Q47455\|PCOD_ECOLX |
| 18618_plasmid_AA831_1 | pcoE | *Phytobacter diazotrophicus* | Pd-PT7 | 2 | KMIJBH_0052 | BAC0307\|pcoE\|sp\|Q47459\|PCOE_ECOLX | 90.972 | 144 | 13 | 0 | 1 | 144 | 1 | 144 | 1.94e-83 | 237 | 100 | BAC0307\|pcoE\|sp\|Q47459\|PCOE_ECOLX |
| 18618_plasmid_AA831_1 | pcoR | *Phytobacter diazotrophicus* | Pd-PT7 | 2 | KMIJBH_0054 | BAC0308\|pcoR\|sp\|Q47456\|PCOR_ECOLX | 100 | 226 | 0 | 0 | 1 | 226 | 1 | 226 | 6,75E-153 | 457 | 100 | BAC0308\|pcoR\|sp\|Q47456\|PCOR_ECOLX |
| 18618_plasmid_AA831_1 | pcoS | *Phytobacter diazotrophicus* | Pd-PT7 | 2 | KMIJBH_0053 | BAC0309\|pcoS\|sp\|Q47457\|PCOS_ECOLX | 98.712 | 466 | 6 | 0 | 1 | 466 | 1 | 466 | 0 | 945 | 100 | BAC0309\|pcoS\|sp\|Q47457\|PCOS_ECOLX |
| 18618_plasmid_AA831_1 | silA | *Phytobacter diazotrophicus* | Pd-PT7 | 2 | KMIJBH_0065 | BAC0341\|silA\|sp\|Q9ZHC9\|SILA_SALTM | 98.569 | 1048 | 15 | 0 | 1 | 1048 | 1 | 1048 | 0 | 2098 | 100 | BAC0341\|silA\|sp\|Q9ZHC9\|SILA_SALTM |
| 18618_plasmid_AA831_1 | silB | *Phytobacter diazotrophicus* | Pd-PT7 | 2 | KMIJBH_0066 | BAC0342\|silB\|sp\|Q9ZHD0\|SILB_SALTM | 97.442 | 430 | 11 | 0 | 1 | 430 | 1 | 430 | 0 | 863 | 100 | BAC0342\|silB\|sp\|Q9ZHD0\|SILB_SALTM |
| 18618_plasmid_AA831_1 | silC | *Phytobacter diazotrophicus* | Pd-PT7 | 2 | KMIJBH_0068 | BAC0343\|silC\|sp\|Q9ZHD2\|SILC_SALTM | 96.746 | 461 | 15 | 0 | 1 | 461 | 1 | 461 | 0 | 906 | 100 | BAC0343\|silC\|sp\|Q9ZHD2\|SILC_SALTM |
| 18618_plasmid_AA831_1 | silE | *Phytobacter diazotrophicus* | Pd-PT7 | 2 | KMIJBH_0071 | BAC0344\|silE\|sp\|Q9Z4N3\|SILE_SALTM | 87.413 | 143 | 18 | 0 | 1 | 143 | 1 | 143 | 9.17e-92 | 258 | 100 | BAC0344\|silE\|sp\|Q9Z4N3\|SILE_SALTM |
| 18618_plasmid_AA831_1 | silF | *Phytobacter diazotrophicus* | Pd-PT7 | 2 | KMIJBH_0067 | tr\|R4WBT7\|R4WBT7_KLEPN | 97.436 | 117 | 3 | 0 | 1 | 117 | 1 | 117 | 3.67e-83 | 234 | 100 | tr\|R4WBT7\|R4WBT7_KLEPN |
| 18618_plasmid_AA831_1 | silP | *Phytobacter diazotrophicus* | Pd-PT7 | 2 | KMIJBH_0063 | BAC0346\|silP\|sp\|Q9ZHC7\|SILP_SALTM | 97.052 | 814 | 23 | 1 | 1 | 813 | 11 | 824 | 0 | 1610 | 100 | BAC0346\|silP\|sp\|Q9ZHC7\|SILP_SALTM |
| 18618_plasmid_AA831_1 | silR | *Phytobacter diazotrophicus* | Pd-PT7 | 2 | KMIJBH_0069 | BAC0347\|silR\|sp\|Q9ZHD3\|SILR_SALTM | 92.544 | 228 | 15 | 2 | 1 | 226 | 1 | 228 | 2,67E-136 | 417 | 100 | BAC0347\|silR\|sp\|Q9ZHD3\|SILR_SALTM |
| 18618_plasmid_AA831_1 | silS | *Phytobacter diazotrophicus* | Pd-PT7 | 2 | KMIJBH_0070 | BAC0348\|silS\|sp\|Q9ZHD4\|SILS_SALTM | 90.909 | 495 | 41 | 3 | 1 | 491 | 1 | 495 | 0 | 908 | 100 | BAC0348\|silS\|sp\|Q9ZHD4\|SILS_SALTM |
| 18618_plasmid_AA831_2 | arsA | *Phytobacter diazotrophicus* | Pd-PT7 | 36 | PMMOLD_064 | BAC0030\|arsA\|sp\|P52145\|ARSA2_ECOLX | 99.142 | 583 | 5 | 0 | 1 | 583 | 1 | 583 | 0 | 1181 | 100 | BAC0030\|arsA\|sp\|P52145\|ARSA2_ECOLX |
| 18618_plasmid_AA831_2 | arsB | *Phytobacter diazotrophicus* | Pd-PT7 | 36 | PMMOLD_063 | BAC0576\|arsB\|sp\|P52146\|ARSB2_ECOLX | 99.534 | 429 | 2 | 0 | 1 | 429 | 1 | 429 | 0 | 822 | 100 | BAC0576\|arsB\|sp\|P52146\|ARSB2_ECOLX |
| 18618_plasmid_AA831_2 | arsC | *Phytobacter diazotrophicus* | Pd-PT7 | 36 | PMMOLD_062 | BAC0583\|arsC\|sp\|P52147\|ARSC2_ECOLX | 99.291 | 141 | 1 | 0 | 1 | 141 | 1 | 141 | 1.43e-102 | 285 | 100 | BAC0583\|arsC\|sp\|P52147\|ARSC2_ECOLX |
| 18618_plasmid_AA831_2 | arsD | *Phytobacter diazotrophicus* | Pd-PT7 | 36 | PMMOLD_065 | BAC0587\|arsD\|sp\|P52148\|ARSD2_ECOLX | 98.333 | 120 | 2 | 0 | 1 | 120 | 1 | 120 | 1,76E-71 | 245 | 100 | BAC0587\|arsD\|sp\|P52148\|ARSD2_ECOLX |
| 18618_plasmid_AA831_2 | arsR | *Phytobacter diazotrophicus* | Pd-PT7 | 36 | PMMOLD_066 | BAC0591\|arsR\|sp\|P52144\|ARSR2_ECOLX | 100 | 117 | 0 | 0 | 1 | 117 | 1 | 117 | 2.09e-84 | 237 | 100 | BAC0591\|arsR\|sp\|P52144\|ARSR2_ECOLX |
| 18618_plasmid_AA831_2 | silA | *Phytobacter diazotrophicus* | Pd-PT7 | 36 | PMMOLD_036 | BAC0341\|silA\|sp\|Q9ZHC9\|SILA_SALTM | 98.569 | 1048 | 15 | 0 | 1 | 1048 | 1 | 1048 | 0 | 2098 | 100 | BAC0341\|silA\|sp\|Q9ZHC9\|SILA_SALTM |
| 18618_plasmid_AA831_2 | silB | *Phytobacter diazotrophicus* | Pd-PT7 | 36 | PMMOLD_035 | BAC0342\|silB\|sp\|Q9ZHD0\|SILB_SALTM | 97.81 | 411 | 9 | 0 | 1 | 411 | 1 | 411 | 0 | 827 | 97 | BAC0342\|silB\|sp\|Q9ZHD0\|SILB_SALTM |
| 18618_plasmid_AA831_2 | silC | *Phytobacter diazotrophicus* | Pd-PT7 | 36 | PMMOLD_033 | BAC0343\|silC\|sp\|Q9ZHD2\|SILC_SALTM | 96.746 | 461 | 15 | 0 | 1 | 461 | 1 | 461 | 0 | 906 | 100 | BAC0343\|silC\|sp\|Q9ZHD2\|SILC_SALTM |
| 18618_plasmid_AA831_2 | silE | *Phytobacter diazotrophicus* | Pd-PT7 | 36 | PMMOLD_030 | BAC0344\|silE\|sp\|Q9Z4N3\|SILE_SALTM | 85.315 | 143 | 21 | 0 | 1 | 143 | 1 | 143 | 1,68E-72 | 249 | 100 | BAC0344\|silE\|sp\|Q9Z4N3\|SILE_SALTM |
| 18618_plasmid_AA831_2 | silF | *Phytobacter diazotrophicus* | Pd-PT7 | 36 | PMMOLD_034 | tr\|R4WBT7\|R4WBT7_KLEPN | 97.436 | 117 | 3 | 0 | 1 | 117 | 1 | 117 | 3.67e-83 | 234 | 100 | tr\|R4WBT7\|R4WBT7_KLEPN |
| 18618_plasmid_AA831_2 | silP | *Phytobacter diazotrophicus* | Pd-PT7 | 36 | PMMOLD_039 | BAC0346\|silP\|sp\|Q9ZHC7\|SILP_SALTM | 98.342 | 603 | 10 | 0 | 1 | 603 | 126 | 728 | 0 | 1194 | 99 | BAC0346\|silP\|sp\|Q9ZHC7\|SILP_SALTM |
| 18618_plasmid_AA831_2 | silR | *Phytobacter diazotrophicus* | Pd-PT7 | 36 | PMMOLD_032 | BAC0347\|silR\|sp\|Q9ZHD3\|SILR_SALTM | 92.544 | 228 | 15 | 2 | 1 | 226 | 1 | 228 | 2,67E-136 | 417 | 100 | BAC0347\|silR\|sp\|Q9ZHD3\|SILR_SALTM |
| 18618_plasmid_AA831_2 | silS | *Phytobacter diazotrophicus* | Pd-PT7 | 36 | PMMOLD_031 | BAC0348\|silS\|sp\|Q9ZHD4\|SILS_SALTM | 90.891 | 494 | 41 | 3 | 1 | 490 | 1 | 494 | 0 | 904 | 99 | BAC0348\|silS\|sp\|Q9ZHD4\|SILS_SALTM |
| 18618_plasmid_AA831_2 | terA | *Phytobacter diazotrophicus* | Pd-PT7 | 36 | PMMOLD_020 | BAC0386\|terA\|sp\|P18778\|TERA_ALCSP | 85.924 | 341 | 46 | 1 | 45 | 385 | 1 | 339 | 0 | 568 | 89 | BAC0386\|terA\|sp\|P18778\|TERA_ALCSP |
| 18618_plasmid_AA831_2 | terC | *Phytobacter diazotrophicus* | Pd-PT7 | 36 | PMMOLD_022 | BAC0388\|terC\|sp\|P18780\|TERC_ALCSP | 95.376 | 346 | 16 | 0 | 1 | 346 | 1 | 346 | 0 | 664 | 100 | BAC0388\|terC\|sp\|P18780\|TERC_ALCSP |
| 18618_plasmid_AA831_2 | terD | *Phytobacter diazotrophicus* | Pd-PT7 | 36 | PMMOLD_023 | BAC0389\|terD\|sp\|P18781\|TERD_ALCSP | 95.833 | 192 | 8 | 0 | 1 | 192 | 1 | 192 | 3.93e-137 | 376 | 100 | BAC0389\|terD\|sp\|P18781\|TERD_ALCSP |
| 18618_plasmid_AA831_2 | terE | *Phytobacter diazotrophicus* | Pd-PT7 | 36 | PMMOLD_024 | BAC0390\|terE\|sp\|P18782\|TERE_ALCSP | 92.67 | 191 | 14 | 0 | 1 | 191 | 1 | 191 | 1,31E-116 | 365 | 100 | BAC0390\|terE\|sp\|P18782\|TERE_ALCSP |
| 18618_plasmid_AA831_2 | terZ | *Phytobacter diazotrophicus* | Pd-PT7 | 36 | PMMOLD_019 | BAC0392\|terZ\|sp\|Q52353\|TERZ_SERMA | 84.375 | 192 | 30 | 0 | 1 | 192 | 1 | 192 | 2,11E-96 | 314 | 99 | BAC0392\|terZ\|sp\|Q52353\|TERZ_SERMA |
| 18674_plasmid_0 | merA | *Phytobacter diazotrophicus* | Pd-PT1 | 1 | PAIODP_0024 | sp\|P94702\|MERA_ENTAG | 99.465 | 561 | 3 | 0 | 1 | 561 | 1 | 561 | 0 | 1131 | 100 | sp\|P94702\|MERA_ENTAG |
| 18674_plasmid_0 | merC | *Phytobacter diazotrophicus* | Pd-PT1 | 1 | PAIODP_0023 | BAC0664\|merC\|tr\|O66048\|O66048_PSEST | 80.142 | 141 | 28 | 0 | 1 | 141 | 1 | 141 | 2,01E-63 | 226 | 100 | BAC0664\|merC\|tr\|O66048\|O66048_PSEST |
| 18674_plasmid_0 | merD | *Phytobacter diazotrophicus* | Pd-PT1 | 1 | PAIODP_0025 | sp\|P0A2Q7\|MERD_ENTAG | 100 | 121 | 0 | 0 | 1 | 121 | 1 | 121 | 1.72e-83 | 235 | 100 | sp\|P0A2Q7\|MERD_ENTAG |
| 18674_plasmid_0 | merE | *Phytobacter diazotrophicus* | Pd-PT1 | 1 | PAIODP_0026 | BAC0672\|merE\|tr\|Q79BE4\|Q79BE4_PSEST | 96.154 | 78 | 3 | 0 | 1 | 78 | 1 | 78 | 2,00E-51 | 150 | 100 | BAC0672\|merE\|tr\|Q79BE4\|Q79BE4_PSEST |
| 18674_plasmid_0 | merP | *Phytobacter diazotrophicus* | Pd-PT1 | 1 | PAIODP_0022 | sp\|P0A218\|MERP_ENTCL | 100 | 91 | 0 | 0 | 1 | 91 | 1 | 91 | 9,90E-49 | 182 | 100 | sp\|P0A218\|MERP_ENTCL |
| 18674_plasmid_0 | merR | *Phytobacter diazotrophicus* | Pd-PT1 | 1 | PAIODP_0020 | BAC0689\|merR\|tr\|Q934S8\|Q934S8_THIFE | 88.742 | 151 | 17 | 0 | 1 | 151 | 1 | 151 | 1.76e-98 | 275 | 100 | BAC0689\|merR\|tr\|Q934S8\|Q934S8_THIFE |
| 18674_plasmid_0 | merT | *Phytobacter diazotrophicus* | Pd-PT1 | 1 | PAIODP_0021 | sp\|P94700\|MERT_ENTAG | 100 | 120 | 0 | 0 | 2 | 121 | 7 | 126 | 2.75e-84 | 237 | 99 | sp\|P94700\|MERT_ENTAG |

| | | | | | | | | | | | | | | | | | |
|---|---|---|---|---|---|---|---|---|---|---|---|---|---|---|---|---|---|
| 18674_chromosome | acrA | *Phytobacter diazotrophicus* | Pd-PT1 | PIKJJO_03619 | BAC0005\|acrA\|sp\|P0AE06\|ACRA_ECOLI | 84.171 | 398 | 62 | 1 | 1 | 398 | 1 | 397 | 0 | 642 | 100 | BAC0005\|acrA\|sp\|P0AE06\|ACRA_ECOLI |
| 18674_chromosome | acrB | *Phytobacter diazotrophicus* | Pd-PT1 | PIKJJO_03618 | BAC0006\|acrB\|sp\|P31224\|ACRB_ECOLI | 89.228 | 1049 | 113 | 0 | 1 | 1049 | 1 | 1049 | 0 | 1907 | 100 | BAC0006\|acrB\|sp\|P31224\|ACRB_ECOLI |
| 18674_chromosome | acrD | *Phytobacter diazotrophicus* | Pd-PT1 | PIKJJO_02310 | BAC0563\|acrD\|tr\|Q8ZN77\|Q8ZN77_SALTY | 90.725 | 1035 | 96 | 0 | 1 | 1035 | 1 | 1035 | 0 | 1945 | 99 | BAC0563\|acrD\|tr\|Q8ZN77\|Q8ZN77_SALTY |
| 18674_chromosome | actP/yjcG | *Phytobacter diazotrophicus* | Pd-PT1 | PIKJJO_03340 | BAC0564\|actP/yjcG\|sp\|P32705\|ACTP_ECOL | 90.71 | 549 | 51 | 0 | 1 | 549 | 1 | 549 | 0 | 1009 | 100 | BAC0564\|actP/yjcG\|sp\|P32705\|ACTP_ECOLI |
| 18674_chromosome | arsB | *Phytobacter diazotrophicus* | Pd-PT1 | PIKJJO_05156 | BAC0577\|arsB\|sp\|P74985\|ARSB_YEREN | 90.443 | 429 | 41 | 0 | 1 | 429 | 1 | 429 | 0 | 769 | 100 | BAC0577\|arsB\|sp\|P74985\|ARSB_YEREN |
| 18674_chromosome | arsC | *Phytobacter diazotrophicus* | Pd-PT1 | PIKJJO_02704 | BAC0584\|arsC\|sp\|O50595\|ARSC_ACIMA | 92.199 | 141 | 11 | 0 | 1 | 141 | 1 | 141 | 3,26E-80 | 269 | 100 | BAC0584\|arsC\|sp\|O50595\|ARSC_ACIMA |
| 18674_chromosome | arsC | *Phytobacter diazotrophicus* | Pd-PT1 | PIKJJO_05155 | BAC0584\|arsC\|sp\|O50595\|ARSC_ACIMA | 83.688 | 141 | 23 | 0 | 1 | 141 | 1 | 141 | 3,01E-75 | 256 | 100 | BAC0584\|arsC\|sp\|O50595\|ARSC_ACIMA |
| 18674_chromosome | arsH | *Phytobacter diazotrophicus* | Pd-PT1 | PIKJJO_05158 | BAC0034\|arsH\|tr\|E8PS81\|E8PS81_YERPE | 92.241 | 232 | 18 | 0 | 1 | 232 | 1 | 232 | 7,10E-150 | 450 | 100 | BAC0034\|arsH\|tr\|E8PS81\|E8PS81_YERPE |
| 18674_chromosome | arsR | *Phytobacter diazotrophicus* | Pd-PT1 | PIKJJO_05157 | BAC0588\|arsR\|tr\|P74986\|P74986_YEREN | 82.178 | 101 | 17 | 1 | 1 | 100 | 1 | 101 | 9.43e-59 | 172 | 94 | BAC0588\|arsR\|tr\|P74986\|P74986_YEREN |
| 18674_chromosome | baeR | *Phytobacter diazotrophicus* | Pd-PT1 | PIKJJO_00514 | BAC0039\|baeR\|sp\|P69228\|BAER_ECOLI | 93.75 | 240 | 15 | 0 | 1 | 240 | 1 | 240 | 7,63E-154 | 461 | 100 | BAC0039\|baeR\|sp\|P69228\|BAER_ECOLI |
| 18674_chromosome | bcr | *Phytobacter diazotrophicus* | Pd-PT1 | PIKJJO_02035 | BAC0041\|bcr\|sp\|P28246\|BCR_ECOLI | 85.859 | 396 | 56 | 0 | 1 | 396 | 1 | 396 | 0 | 662 | 99 | BAC0041\|bcr\|sp\|P28246\|BCR_ECOLI |
| 18674_chromosome | bhsA/ycfR/com | *Phytobacter diazotrophicus* | Pd-PT1 | PIKJJO_03025 | BAC0049\|bhsA/ycfR/comC\|sp\|P0AB40\|BHSA | 81.176 | 85 | 16 | 0 | 1 | 85 | 1 | 85 | 2,21E-31 | 141 | 100 | BAC0049\|bhsA/ycfR/comC\|sp\|P0AB40\|BHSA_ |
| 18674_chromosome | copA | *Phytobacter diazotrophicus* | Pd-PT1 | PIKJJO_04129 | BAC0725\|copA\|sp\|Q59385\|COPA_ECOLI | 85.252 | 834 | 122 | 1 | 1 | 833 | 1 | 834 | 0 | 1394 | 100 | BAC0725\|copA\|sp\|Q59385\|COPA_ECOLI |
| 18674_chromosome | corA | *Phytobacter diazotrophicus* | Pd-PT1 | PIKJJO_03459 | BAC0641\|corA\|sp\|P0A2R8\|CORA_SALTY | 95.253 | 316 | 15 | 0 | 1 | 316 | 1 | 316 | 0 | 616 | 100 | BAC0641\|corA\|sp\|P0A2R8\|CORA_SALTY |
| 18674_chromosome | corC | *Phytobacter diazotrophicus* | Pd-PT1 | PIKJJO_01127 | BAC0088\|corC\|sp\|P0A2L3\|CORC_SALTY | 93.836 | 292 | 17 | 1 | 1 | 291 | 1 | 292 | 0 | 529 | 100 | BAC0088\|corC\|sp\|P0A2L3\|CORC_SALTY |
| 18674_chromosome | corD | *Phytobacter diazotrophicus* | Pd-PT1 | PIKJJO_05002 | BAC0644\|corD\|sp\|Q56017\|APAG_SALTY | 84.8 | 125 | 19 | 0 | 1 | 125 | 1 | 125 | 2.34e-77 | 220 | 100 | BAC0644\|corD\|sp\|Q56017\|APAG_SALTY |
| 18674_chromosome | cpxA | *Phytobacter diazotrophicus* | Pd-PT1 | PIKJJO_04067 | BAC0532\|cpxA\|tr\|C4WZK5\|C4WZK5_KLEPN | 94.53 | 457 | 25 | 0 | 1 | 457 | 1 | 457 | 0 | 822 | 100 | BAC0532\|cpxA\|tr\|C4WZK5\|C4WZK5_KLEPN |
| 18674_chromosome | cpxR | *Phytobacter diazotrophicus* | Pd-PT1 | PIKJJO_04068 | BAC0533\|cpxR\|tr\|C4WZK6\|C4WZK6_KLEPN | 96.121 | 232 | 9 | 0 | 1 | 232 | 1 | 232 | 4.62e-155 | 425 | 100 | BAC0533\|cpxR\|tr\|C4WZK6\|C4WZK6_KLEPN |
| 18674_chromosome | cueR/ybbI | *Phytobacter diazotrophicus* | Pd-PT1 | PIKJJO_04171 | BAC0105\|cueR/ybbI\|sp\|P0A9G4\|CUER_ECO | 84.328 | 134 | 21 | 0 | 1 | 134 | 1 | 134 | 2.71e-86 | 243 | 97 | BAC0105\|cueR/ybbI\|sp\|P0A9G4\|CUER_ECOL |
| 18674_chromosome | cutA | *Phytobacter diazotrophicus* | Pd-PT1 | PIKJJO_03162 | BAC0113\|cutA\|sp\|P69488\|CUTA_ECOLI | 80.392 | 102 | 20 | 0 | 6 | 107 | 11 | 112 | 8.94e-61 | 177 | 95 | BAC0113\|cutA\|sp\|P69488\|CUTA_ECOLI |
| 18674_chromosome | cutE/lnt | *Phytobacter diazotrophicus* | Pd-PT1 | PIKJJO_01126 | BAC0115\|cutE/lnt\|sp\|P23930\|LNT_ECOLI | 83.398 | 512 | 85 | 0 | 1 | 512 | 1 | 512 | 0 | 882 | 100 | BAC0115\|cutE/lnt\|sp\|P23930\|LNT_ECOLI |
| 18674_chromosome | dsbA | *Phytobacter diazotrophicus* | Pd-PT1 | PIKJJO_04007 | BAC0136\|dsbA\|sp\|P0AEG4\|DSBA_ECOLI | 80.769 | 208 | 39 | 1 | 1 | 207 | 1 | 208 | 3,51E-114 | 360 | 100 | BAC0136\|dsbA\|sp\|P0AEG4\|DSBA_ECOLI |
| 18674_chromosome | dsbB | *Phytobacter diazotrophicus* | Pd-PT1 | PIKJJO_00848 | BAC0137\|dsbB\|sp\|P0A6M2\|DSBB_ECOLI | 82.955 | 176 | 30 | 0 | 1 | 176 | 1 | 176 | 1.18e-112 | 313 | 100 | BAC0137\|dsbB\|sp\|P0A6M2\|DSBB_ECOLI |
| 18674_chromosome | dsbC | *Phytobacter diazotrophicus* | Pd-PT1 | PIKJJO_03945 | BAC0138\|dsbC\|sp\|P0AEG6\|DSBC_ECOLI | 82.278 | 237 | 41 | 1 | 1 | 237 | 1 | 236 | 5,42E-135 | 412 | 100 | BAC0138\|dsbC\|sp\|P0AEG6\|DSBC_ECOLI |
| 18674_chromosome | emmdR | *Phytobacter diazotrophicus* | Pd-PT1 | PIKJJO_05367 | BAC0146\|emmdR\|tr\|D5CJ69\|D5CJ69_ENTC | 89.542 | 459 | 48 | 0 | 1 | 459 | 1 | 459 | 0 | 825 | 99 | BAC0146\|emmdR\|tr\|D5CJ69\|D5CJ69_ENTCC |
| 18674_chromosome | emrA | *Phytobacter diazotrophicus* | Pd-PT1 | PIKJJO_04320 | BAC0147\|emrA\|sp\|P27303\|EMRA_ECOLI | 83.077 | 390 | 66 | 0 | 1 | 390 | 1 | 390 | 0 | 659 | 100 | BAC0147\|emrA\|sp\|P27303\|EMRA_ECOLI |
| 18674_chromosome | emrB | *Phytobacter diazotrophicus* | Pd-PT1 | PIKJJO_04321 | BAC0148\|emrB\|sp\|P0AEJ0\|EMRB_ECOLI | 94.024 | 502 | 30 | 0 | 1 | 502 | 1 | 502 | 0 | 939 | 98 | BAC0148\|emrB\|sp\|P0AEJ0\|EMRB_ECOLI |
| 18674_chromosome | emrD | *Phytobacter diazotrophicus* | Pd-PT1 | PIKJJO_02869 | BAC0149\|emrD\|sp\|P31442\|EMRD_ECOLI | 82.308 | 390 | 69 | 0 | 1 | 390 | 1 | 390 | 0 | 566 | 94 | BAC0149\|emrD\|sp\|P31442\|EMRD_ECOLI |
| 18674_chromosome | emrR | *Phytobacter diazotrophicus* | Pd-PT1 | PIKJJO_04319 | BAC0559\|emrR\|sp\|P0ACR9\|MPRA_ECOLI | 91.429 | 175 | 15 | 0 | 1 | 175 | 1 | 175 | 1,52E-105 | 335 | 99 | BAC0559\|emrR\|sp\|P0ACR9\|MPRA_ECOLI |
| 18674_chromosome | fabI | *Phytobacter diazotrophicus* | Pd-PT1 | PIKJJO_00931 | BAC0156\|fabI\|sp\|P0AEK4\|FABI_ECOLI | 93.893 | 262 | 16 | 0 | 1 | 262 | 1 | 262 | 0 | 510 | 100 | BAC0156\|fabI\|sp\|P0AEK4\|FABI_ECOLI |
| 18674_chromosome | fieF/yiip | *Phytobacter diazotrophicus* | Pd-PT1 | PIKJJO_04070 | BAC0167\|fieF/yiip\|sp\|P69380\|FIEF_ECOLI | 88.356 | 292 | 34 | 0 | 1 | 292 | 1 | 292 | 0 | 516 | 99 | BAC0167\|fieF/yiip\|sp\|P69380\|FIEF_ECOLI |
| 18674_chromosome | glpF | *Phytobacter diazotrophicus* | Pd-PT1 | PIKJJO_04083 | BAC0181\|glpF\|sp\|P0AER0\|GLPF_ECOLI | 89.362 | 282 | 29 | 1 | 1 | 282 | 1 | 281 | 0 | 515 | 100 | BAC0181\|glpF\|sp\|P0AER0\|GLPF_ECOLI |
| 18674_chromosome | ibpA | *Phytobacter diazotrophicus* | Pd-PT1 | PIKJJO_02859 | BAC0194\|ibpA\|sp\|P0C054\|IBPA_ECOLI | 94.161 | 137 | 8 | 0 | 1 | 137 | 1 | 137 | 9,34E-80 | 265 | 100 | BAC0194\|ibpA\|sp\|P0C054\|IBPA_ECOLI |
| 18674_chromosome | ibpB | *Phytobacter diazotrophicus* | Pd-PT1 | PIKJJO_02860 | BAC0195\|ibpB\|sp\|P0C058\|IBPB_ECOLI | 80.986 | 142 | 27 | 0 | 1 | 142 | 1 | 142 | 2,54E-70 | 244 | 100 | BAC0195\|ibpB\|sp\|P0C058\|IBPB_ECOLI |
| 18674_chromosome | iclR | *Phytobacter diazotrophicus* | Pd-PT1 | PIKJJO_03412 | BAC0196\|iclR\|sp\|P16528\|ICLR_ECOLI | 87.591 | 274 | 34 | 0 | 1 | 274 | 1 | 274 | 0 | 497 | 99 | BAC0196\|iclR\|sp\|P16528\|ICLR_ECOLI |
| 18674_chromosome | kexD | *Phytobacter diazotrophicus* | Pd-PT1 | PIKJJO_02686 | BAC0492\|kexD\|tr\|A6TA71\|A6TA71_KLEP7 | 85.921 | 1037 | 146 | 0 | 1 | 1037 | 1 | 1037 | 0 | 1835 | 99 | BAC0492\|kexD\|tr\|A6TA71\|A6TA71_KLEP7 |
| 18674_chromosome | kpnE | *Phytobacter diazotrophicus* | Pd-PT1 | PIKJJO_02724 | BAC0476\|kpnE\|tr\|C4X7Z3\|C4X7Z3_KLEPN | 81.667 | 120 | 22 | 0 | 1 | 120 | 1 | 120 | 1.63e-65 | 189 | 100 | BAC0476\|kpnE\|tr\|C4X7Z3\|C4X7Z3_KLEPN |
| 18674_chromosome | kpnF | *Phytobacter diazotrophicus* | Pd-PT1 | PIKJJO_02725 | BAC0477\|kpnF\|tr\|C4X7Z4\|C4X7Z4_KLEPN | 83.486 | 109 | 18 | 0 | 1 | 109 | 1 | 109 | 6.4e-63 | 182 | 100 | BAC0477\|kpnF\|tr\|C4X7Z4\|C4X7Z4_KLEPN |
| 18674_chromosome | kpnO | *Phytobacter diazotrophicus* | Pd-PT1 | PIKJJO_02016 | BAC0529\|kpnO\|tr\|C4XBC3\|C4XBC3_KLEPN | 82.133 | 375 | 55 | 3 | 1 | 373 | 1 | 365 | 0 | 605 | 100 | BAC0529\|kpnO\|tr\|C4XBC3\|C4XBC3_KLEPN |
| 18674_chromosome | marA | *Phytobacter diazotrophicus* | Pd-PT1 | PIKJJO_05268 | BAC0560\|marA\|sp\|P0ACH5\|MARA_ECOLI | 92.126 | 127 | 10 | 0 | 1 | 127 | 1 | 127 | 2,63E-71 | 245 | 100 | BAC0560\|marA\|sp\|P0ACH5\|MARA_ECOLI |
| 18674_chromosome | marR | *Phytobacter diazotrophicus* | Pd-PT1 | PIKJJO_05269 | BAC0561\|marR\|sp\|P27245\|MARR_ECOLI | 86.806 | 144 | 19 | 0 | 11 | 154 | 1 | 144 | 8.17e-94 | 263 | 94 | BAC0561\|marR\|sp\|P27245\|MARR_ECOLI |
| 18674_chromosome | mdfA/cmr | *Phytobacter diazotrophicus* | Pd-PT1 | PIKJJO_03227 | BAC0208\|mdfA/cmr\|sp\|P0AEY8\|MDFA_ECO | 87.286 | 409 | 52 | 0 | 1 | 409 | 1 | 409 | 0 | 716 | 99 | BAC0208\|mdfA/cmr\|sp\|P0AEY8\|MDFA_ECOL |
| 18674_chromosome | mdtB/yegN | *Phytobacter diazotrophicus* | Pd-PT1 | PIKJJO_00510 | BAC0211\|mdtB/yegN\|sp\|P76398\|MDTB_ECO | 90.192 | 1040 | 102 | 0 | 1 | 1040 | 1 | 1040 | 0 | 1837 | 100 | BAC0211\|mdtB/yegN\|sp\|P76398\|MDTB_ECOL |
| 18674_chromosome | mdtC/yegO | *Phytobacter diazotrophicus* | Pd-PT1 | PIKJJO_00511 | BAC0212\|mdtC/yegO\|sp\|P76399\|MDTC_ECO | 89.561 | 1025 | 107 | 0 | 1 | 1025 | 1 | 1025 | 0 | 1819 | 100 | BAC0212\|mdtC/yegO\|sp\|P76399\|MDTC_ECO |
| 18674_chromosome | mdtG/yceE | *Phytobacter diazotrophicus* | Pd-PT1 | PIKJJO_03088 | BAC0215\|mdtG/yceE\|sp\|P25744\|MDTG_ECO | 83.168 | 404 | 68 | 0 | 2 | 405 | 5 | 408 | 0 | 660 | 99 | BAC0215\|mdtG/yceE\|sp\|P25744\|MDTG_ECO |
| 18674_chromosome | mdtK/ydhE | *Phytobacter diazotrophicus* | Pd-PT1 | PIKJJO_02584 | BAC0218\|mdtK/ydhE\|sp\|P37340\|MDTK_ECO | 89.278 | 457 | 49 | 0 | 1 | 457 | 1 | 457 | 0 | 814 | 100 | BAC0218\|mdtK/ydhE\|sp\|P37340\|MDTK_ECOL |
| 18674_chromosome | mgtA | *Phytobacter diazotrophicus* | Pd-PT1 | PIKJJO_00473 | BAC0087\|mgtA\|sp\|P0ABB8\|ATMA_ECOLI | 85.128 | 901 | 131 | 1 | 1 | 901 | 1 | 898 | 0 | 1600 | 100 | BAC0087\|mgtA\|sp\|P0ABB8\|ATMA_ECOLI |
| 18674_chromosome | mntH/yfeP | *Phytobacter diazotrophicus* | Pd-PT1 | PIKJJO_00308 | BAC0251\|mntH/yfeP\|sp\|P0A769\|MNTH_ECO | 90.291 | 412 | 40 | 0 | 1 | 412 | 1 | 412 | 0 | 731 | 100 | BAC0251\|mntH/yfeP\|sp\|P0A769\|MNTH_ECOL |
| 18674_chromosome | mntP/yebN | *Phytobacter diazotrophicus* | Pd-PT1 | PIKJJO_01294 | BAC0252\|mntP/yebN\|sp\|P76264\|MNTP_ECO | 82.796 | 186 | 32 | 0 | 1 | 186 | 1 | 186 | 2.72e-113 | 316 | 99 | BAC0252\|mntP/yebN\|sp\|P76264\|MNTP_ECO |
| 18674_chromosome | mntR | *Phytobacter diazotrophicus* | Pd-PT1 | PIKJJO_01811 | BAC0253\|mntR\|sp\|P0A9F1\|MNTR_ECOLI | 89.542 | 153 | 15 | 1 | 1 | 152 | 1 | 153 | 6,73E-81 | 269 | 97 | BAC0253\|mntR\|sp\|P0A9F1\|MNTR_ECOLI |
| 18674_chromosome | modA | *Phytobacter diazotrophicus* | Pd-PT1 | PIKJJO_01869 | BAC0609\|modA\|sp\|P37329\|MODA_ECOLI | 83.529 | 255 | 42 | 0 | 1 | 255 | 1 | 255 | 6.3e-160 | 439 | 99 | BAC0609\|modA\|sp\|P37329\|MODA_ECOLI |
| 18674_chromosome | modB | *Phytobacter diazotrophicus* | Pd-PT1 | PIKJJO_01868 | BAC0610\|modB\|sp\|P0AF01\|MODB_ECOLI | 91.703 | 229 | 19 | 0 | 1 | 229 | 1 | 229 | 1.23e-140 | 388 | 100 | BAC0610\|modB\|sp\|P0AF01\|MODB_ECOLI |
| 18674_chromosome | modC | *Phytobacter diazotrophicus* | Pd-PT1 | PIKJJO_01867 | BAC0611\|modC\|sp\|P09833\|MODC_ECOLI | 85.795 | 352 | 50 | 0 | 1 | 352 | 1 | 352 | 0 | 583 | 100 | BAC0611\|modC\|sp\|P09833\|MODC_ECOLI |
| 18674_chromosome | modE | *Phytobacter diazotrophicus* | Pd-PT1 | PIKJJO_01872 | BAC0608\|modE\|sp\|P0A9G8\|MODE_ECOLI | 82.061 | 262 | 47 | 0 | 1 | 262 | 1 | 262 | 1.69e-141 | 393 | 100 | BAC0608\|modE\|sp\|P0A9G8\|MODE_ECOLI |
| 18674_chromosome | nfsA | *Phytobacter diazotrophicus* | Pd-PT1 | PIKJJO_03243 | BAC0540\|nfsA\|sp\|P17117\|NFSA_ECOLI | 81.667 | 240 | 44 | 0 | 1 | 240 | 1 | 240 | 3,13E-128 | 398 | 100 | BAC0540\|nfsA\|sp\|P17117\|NFSA_ECOLI |
| 18674_chromosome | nikA | *Phytobacter diazotrophicus* | Pd-PT1 | PIKJJO_00273 | BAC0270\|nikA\|sp\|P33590\|NIKA_ECOLI | 80.88 | 523 | 100 | 0 | 1 | 523 | 2 | 524 | 0 | 899 | 100 | BAC0270\|nikA\|sp\|P33590\|NIKA_ECOLI |
| 18674_chromosome | nikB | *Phytobacter diazotrophicus* | Pd-PT1 | PIKJJO_00272 | BAC0271\|nikB\|sp\|P33591\|NIKB_ECOLI | 84.076 | 314 | 50 | 0 | 1 | 314 | 1 | 314 | 0 | 548 | 100 | BAC0271\|nikB\|sp\|P33591\|NIKB_ECOLI |
| 18674_chromosome | nikC | *Phytobacter diazotrophicus* | Pd-PT1 | PIKJJO_00271 | BAC0272\|nikC\|sp\|P0AFA9\|NIKC_ECOLI | 84.477 | 277 | 43 | 0 | 1 | 277 | 1 | 277 | 5.59e-163 | 449 | 100 | BAC0272\|nikC\|sp\|P0AFA9\|NIKC_ECOLI |
| 18674_chromosome | nikR | *Phytobacter diazotrophicus* | Pd-PT1 | PIKJJO_00268 | BAC0275\|nikR\|sp\|P0A6Z6\|NIKR_ECOLI | 81.818 | 132 | 24 | 0 | 1 | 132 | 1 | 132 | 2.55e-68 | 198 | 89 | BAC0275\|nikR\|sp\|P0A6Z6\|NIKR_ECOLI |
| 18674_chromosome | oqxA | *Phytobacter diazotrophicus* | Pd-PT1 | PIKJJO_04458 | BAC0294\|oqxA\|tr\|Q69HW3\|Q69HW3_ECOL | 90.537 | 391 | 37 | 0 | 1 | 391 | 1 | 391 | 0 | 684 | 100 | BAC0294\|oqxA\|tr\|Q69HW3\|Q69HW3_ECOLX |
| 18674_chromosome | oqxB | *Phytobacter diazotrophicus* | Pd-PT1 | PIKJJO_04459 | BAC0295\|oqxB\|tr\|Q69HW2\|Q69HW2_ECOL | 96.952 | 1050 | 32 | 0 | 1 | 1050 | 1 | 1050 | 0 | 2056 | 100 | BAC0295\|oqxB\|tr\|Q69HW2\|Q69HW2_ECOLX |
| 18674_chromosome | ostA/lptD | *Phytobacter diazotrophicus* | Pd-PT1 | PIKJJO_05006 | BAC0296\|ostA/lptD\|sp\|P31554\|LPTD_ECOLI | 82.398 | 784 | 134 | 3 | 9 | 788 | 1 | 784 | 0 | 1366 | 99 | BAC0296\|ostA/lptD\|sp\|P31554\|LPTD_ECOLI |
| 18674_chromosome | oxyRkp | *Phytobacter diazotrophicus* | Pd-PT1 | PIKJJO_04119 | BAC0536\|oxyRkp\|tr\|C4WZN6\|C4WZN6_KLE | 97.705 | 305 | 7 | 0 | 1 | 305 | 1 | 305 | 0 | 611 | 100 | BAC0536\|oxyRkp\|tr\|C4WZN6\|C4WZN6_KLEP |
| 18674_chromosome | pcoA | *Phytobacter diazotrophicus* | Pd-PT1 | PIKJJO_01167 | BAC0303\|pcoA\|sp\|Q47452\|PCOA_ECOLX | 100 | 605 | 0 | 0 | 1 | 605 | 1 | 605 | 0 | 1255 | 100 | BAC0303\|pcoA\|sp\|Q47452\|PCOA_ECOLX |
| 18674_chromosome | pcoB | *Phytobacter diazotrophicus* | Pd-PT1 | PIKJJO_01166 | BAC0304\|pcoB\|sp\|Q47453\|PCOB_ECOLX | 100 | 296 | 0 | 0 | 3 | 298 | 1 | 296 | 0 | 609 | 99 | BAC0304\|pcoB\|sp\|Q47453\|PCOB_ECOLX |
| 18674_chromosome | pcoC | *Phytobacter diazotrophicus* | Pd-PT1 | PIKJJO_01165 | BAC0305\|pcoC\|sp\|Q47454\|PCOC_ECOLX | 100 | 126 | 0 | 0 | 1 | 126 | 1 | 126 | 1,04E-75 | 256 | 100 | BAC0305\|pcoC\|sp\|Q47454\|PCOC_ECOLX |
| 18674_chromosome | pcoD | *Phytobacter diazotrophicus* | Pd-PT1 | PIKJJO_01164 | BAC0306\|pcoD\|sp\|Q47455\|PCOD_ECOLX | 99.676 | 309 | 1 | 0 | 1 | 309 | 1 | 309 | 0 | 611 | 100 | BAC0306\|pcoD\|sp\|Q47455\|PCOD_ECOLX |
| 18674_chromosome | pcoE | *Phytobacter diazotrophicus* | Pd-PT1 | PIKJJO_01161 | BAC0307\|pcoE\|sp\|Q47459\|PCOE_ECOLX | 90.972 | 144 | 13 | 0 | 1 | 144 | 1 | 144 | 1.94e-83 | 237 | 100 | BAC0307\|pcoE\|sp\|Q47459\|PCOE_ECOLX |
| 18674_chromosome | pcoR | *Phytobacter diazotrophicus* | Pd-PT1 | PIKJJO_01163 | BAC0308\|pcoR\|sp\|Q47456\|PCOR_ECOLX | 99.558 | 226 | 1 | 0 | 1 | 226 | 1 | 226 | 4.31e-167 | 455 | 100 | BAC0308\|pcoR\|sp\|Q47456\|PCOR_ECOLX |
| 18674_chromosome | pcoS | *Phytobacter diazotrophicus* | Pd-PT1 | PIKJJO_01162 | BAC0309\|pcoS\|sp\|Q47457\|PCOS_ECOLX | 98.712 | 466 | 6 | 0 | 1 | 466 | 1 | 466 | 0 | 945 | 100 | BAC0309\|pcoS\|sp\|Q47457\|PCOS_ECOLX |
| 18674_chromosome | phoB | *Phytobacter diazotrophicus* | Pd-PT1 | PIKJJO_03007 | BAC0530\|phoB\|tr\|C4X6T6\|C4X6T6_KLEPN | 90.991 | 222 | 20 | 0 | 1 | 222 | 15 | 236 | 3,26E-136 | 417 | 99 | BAC0530\|phoB\|tr\|C4X6T6\|C4X6T6_KLEPN |
| 18674_chromosome | phoR | *Phytobacter diazotrophicus* | Pd-PT1 | PIKJJO_03008 | BAC0531\|phoR\|tr\|C4X6T5\|C4X6T5_KLEPN | 81.59 | 478 | 87 | 1 | 1 | 477 | 5 | 482 | 0 | 827 | 99 | BAC0531\|phoR\|tr\|C4X6T5\|C4X6T5_KLEPN |
| 18674_chromosome | pitA | *Phytobacter diazotrophicus* | Pd-PT1 | PIKJJO_01067 | BAC0312\|pitA\|sp\|P0AFJ7\|PITA_ECOLI | 85.972 | 499 | 69 | 1 | 1 | 498 | 1 | 499 | 0 | 845 | 100 | BAC0312\|pitA\|sp\|P0AFJ7\|PITA_ECOLI |
| 18674_chromosome | pstA | *Phytobacter diazotrophicus* | Pd-PT1 | PIKJJO_02829 | BAC0315\|pstA\|sp\|P07654\|PSTA_ECOLI | 91.525 | 295 | 25 | 0 | 1 | 295 | 1 | 295 | 0 | 544 | 100 | BAC0315\|pstA\|sp\|P07654\|PSTA_ECOLI |
| 18674_chromosome | pstB | *Phytobacter diazotrophicus* | Pd-PT1 | PIKJJO_02830 | BAC0316\|pstB\|sp\|P0AAH0\|PSTB_ECOLI | 97.276 | 257 | 7 | 0 | 1 | 257 | 1 | 257 | 0 | 526 | 100 | BAC0316\|pstB\|sp\|P0AAH0\|PSTB_ECOLI |
| 18674_chromosome | pstC | *Phytobacter diazotrophicus* | Pd-PT1 | PIKJJO_02828 | BAC0317\|pstC\|sp\|P0AGH8\|PSTC_ECOLI | 94.984 | 319 | 16 | 0 | 1 | 319 | 1 | 319 | 0 | 594 | 100 | BAC0317\|pstC\|sp\|P0AGH8\|PSTC_ECOLI |
| 18674_chromosome | pstS | *Phytobacter diazotrophicus* | Pd-PT1 | PIKJJO_02827 | BAC0318\|pstS\|sp\|P0AG82\|PSTS_ECOLI | 87.861 | 346 | 42 | 0 | 1 | 346 | 1 | 346 | 0 | 602 | 100 | BAC0318\|pstS\|sp\|P0AG82\|PSTS_ECOLI |
| 18674_chromosome | rcnR/yohL | *Phytobacter diazotrophicus* | Pd-PT1 | PIKJJO_02200 | BAC0332\|rcnR/yohL\|sp\|P64530\|RCNR_ECO | 87.778 | 90 | 11 | 0 | 1 | 90 | 1 | 90 | 2,23E-39 | 161 | 100 | BAC0332\|rcnR/yohL\|sp\|P64530\|RCNR_ECOL |
| 18674_chromosome | robA | *Phytobacter diazotrophicus* | Pd-PT1 | PIKJJO_04930 | BAC0334\|robA\|sp\|P0ACI0\|ROB_ECOLI | 81.315 | 289 | 54 | 0 | 1 | 289 | 1 | 289 | 2,26E-164 | 494 | 100 | BAC0334\|robA\|sp\|P0ACI0\|ROB_ECOLI |
| 18674_chromosome | rpoS | *Phytobacter diazotrophicus* | Pd-PT1 | PIKJJO_03845 | BAC0335\|rpoS\|sp\|P35540\|RPOS_SHIFL | 98.788 | 330 | 4 | 0 | 1 | 330 | 1 | 330 | 0 | 652 | 100 | BAC0335\|rpoS\|sp\|P35540\|RPOS_SHIFL |
| 18674_chromosome | silA | *Phytobacter diazotrophicus* | Pd-PT1 | PIKJJO_01174 | BAC0341\|silA\|sp\|Q9ZHC9\|SILA_SALTM | 99.332 | 1048 | 7 | 0 | 1 | 1048 | 1 | 1048 | 0 | 2106 | 100 | BAC0341\|silA\|sp\|Q9ZHC9\|SILA_SALTM |
| 18674_chromosome | silB | *Phytobacter diazotrophicus* | Pd-PT1 | PIKJJO_01175 | BAC0342\|silB\|sp\|Q9ZHD0\|SILB_SALTM | 96.279 | 430 | 16 | 0 | 1 | 430 | 1 | 430 | 0 | 858 | 100 | BAC0342\|silB\|sp\|Q9ZHD0\|SILB_SALTM |
| 18674_chromosome | silC | *Phytobacter diazotrophicus* | Pd-PT1 | PIKJJO_01177 | BAC0343\|silC\|sp\|Q9ZHD2\|SILC_SALTM | 96.746 | 461 | 15 | 0 | 1 | 461 | 1 | 461 | 0 | 908 | 100 | BAC0343\|silC\|sp\|Q9ZHD2\|SILC_SALTM |
| 18674_chromosome | silE | *Phytobacter diazotrophicus* | Pd-PT1 | PIKJJO_01180 | BAC0344\|silE\|sp\|Q9Z4N3\|SILE_SALTM | 80.42 | 143 | 28 | 0 | 1 | 143 | 1 | 143 | 1.19e-84 | 239 | 100 | BAC0344\|silE\|sp\|Q9Z4N3\|SILE_SALTM |
| 18674_chromosome | silF | *Phytobacter diazotrophicus* | Pd-PT1 | PIKJJO_01176 | tr\|R4WBT7\|R4WBT7_KLEPN | 97.436 | 117 | 3 | 0 | 1 | 117 | 1 | 117 | 1.37e-82 | 232 | 100 | tr\|R4WBT7\|R4WBT7_KLEPN |
| 18674_chromosome | silP | *Phytobacter diazotrophicus* | Pd-PT1 | PIKJJO_01172 | BAC0346\|silP\|sp\|Q9ZHC7\|SILP_SALTM | 98.157 | 814 | 14 | 1 | 1 | 813 | 11 | 824 | 0 | 1625 | 100 | BAC0346\|silP\|sp\|Q9ZHC7\|SILP_SALTM |
| 18674_chromosome | silR | *Phytobacter diazotrophicus* | Pd-PT1 | PIKJJO_01178 | BAC0347\|silR\|sp\|Q9ZHD3\|SILR_SALTM | 92.982 | 228 | 14 | 2 | 1 | 226 | 1 | 228 | 1,07E-136 | 419 | 100 | BAC0347\|silR\|sp\|Q9ZHD3\|SILR_SALTM |
| 18674_chromosome | silS | *Phytobacter diazotrophicus* | Pd-PT1 | PIKJJO_01179 | BAC0348\|silS\|sp\|Q9ZHD4\|SILS_SALTM | 92.713 | 494 | 32 | 3 | 1 | 490 | 1 | 494 | 0 | 922 | 99 | BAC0348\|silS\|sp\|Q9ZHD4\|SILS_SALTM |
| 18674_chromosome | smdA | *Phytobacter diazotrophicus* | Pd-PT1 | PIKJJO_03587 | BAC0353\|smdA\|tr\|A7VN01\|A7VN01_SERMA | 81.261 | 587 | 110 | 0 | 1 | 587 | 1 | 587 | 0 | 951 | 100 | BAC0353\|smdA\|tr\|A7VN01\|A7VN01_SERMA |
| 18674_chromosome | sodA | *Phytobacter diazotrophicus* | Pd-PT1 | PIKJJO_04063 | BAC0368\|sodA\|sp\|P00448\|SODM_ECOLI | 97.087 | 206 | 6 | 0 | 1 | 206 | 1 | 206 | 1,32E-136 | 417 | 100 | BAC0368\|sodA\|sp\|P00448\|SODM_ECOLI |
| 18674_chromosome | sodB | *Phytobacter diazotrophicus* | Pd-PT1 | PIKJJO_02595 | BAC0707\|sodB\|sp\|P0AGD3\|SODF_ECOLI | 90.674 | 193 | 18 | 0 | 1 | 193 | 1 | 193 | 2,05E-117 | 367 | 100 | BAC0707\|sodB\|sp\|P0AGD3\|SODF_ECOLI |

| | | | | | | | | | | | | | | | | | |
|---|---|---|---|---|---|---|---|---|---|---|---|---|---|---|---|---|---|
| 18674_chromosome | soxR | *Phytobacter diazotrophicus* | Pd-PT1 | PIKJJO_03350 | BAC0370\|soxR\|sp\|P0ACS2\|SOXR_ECOLI | 88.816 | 152 | 17 | 0 | 1 | 152 | 1 | 152 | 7,89E-86 | 281 | 100 | BAC0370\|soxR\|sp\|P0ACS2\|SOXR_ECOLI |
| 18674_chromosome | soxS | *Phytobacter diazotrophicus* | Pd-PT1 | PIKJJO_03351 | BAC0371\|soxS\|sp\|P0A9E2\|SOXS_ECOLI | 90.476 | 105 | 10 | 0 | 1 | 105 | 1 | 105 | 3.8e-69 | 197 | 98 | BAC0371\|soxS\|sp\|P0A9E2\|SOXS_ECOLI |
| 18674_chromosome | sugE | *Phytobacter diazotrophicus* | Pd-PT1 | PIKJJO_03177 | BAC0378\|sugE\|sp\|P69937\|SUGE_ECOLI | 87.5 | 104 | 13 | 0 | 1 | 104 | 1 | 104 | 3.32e-59 | 172 | 99 | BAC0378\|sugE\|sp\|P69937\|SUGE_ECOLI |
| 18674_chromosome | tolC | *Phytobacter diazotrophicus* | Pd-PT1 | PIKJJO_01586 | BAC0393\|tolC\|sp\|P02930\|TOLC_ECOLI | 86.57 | 484 | 61 | 2 | 1 | 480 | 1 | 484 | 0 | 825 | 99 | BAC0393\|tolC\|sp\|P02930\|TOLC_ECOLI |
| 18674_chromosome | ychH | *Phytobacter diazotrophicus* | Pd-PT1 | PIKJJO_05162 | BAC0434\|ychH\|sp\|P0AB49\|YCHH_ECOLI | 88.043 | 92 | 10 | 1 | 1 | 91 | 1 | 92 | 9,57E-32 | 140 | 100 | BAC0434\|ychH\|sp\|P0AB49\|YCHH_ECOLI |
| 18674_chromosome | yieF | *Phytobacter diazotrophicus* | Pd-PT1 | PIKJJO_02837 | BAC0541\|yieF\|sp\|P0AGE6\|YIEF_ECOLI | 86.631 | 187 | 25 | 0 | 1 | 187 | 1 | 187 | 2.32e-122 | 338 | 99 | BAC0541\|yieF\|sp\|P0AGE6\|YIEF_ECOLI |
| 18674_chromosome | zntR/yhdM | *Phytobacter diazotrophicus* | Pd-PT1 | PIKJJO_00364 | BAC0462\|zntR/yhdM\|sp\|P0ACS5\|ZNTR_ECO | 86.861 | 137 | 18 | 0 | 1 | 137 | 1 | 137 | 9.85e-90 | 252 | 99 | BAC0462\|zntR/yhdM\|sp\|P0ACS5\|ZNTR_ECO |
| 18674_chromosome | znuB/yebI | *Phytobacter diazotrophicus* | Pd-PT1 | PIKJJO_01339 | BAC0464\|znuB/yebI\|sp\|P39832\|ZNUB_ECOL | 93.103 | 261 | 18 | 0 | 1 | 261 | 1 | 261 | 2,35E-158 | 476 | 100 | BAC0464\|znuB/yebI\|sp\|P39832\|ZNUB_ECOLI |
| 18674_chromosome | znuC/yebM | *Phytobacter diazotrophicus* | Pd-PT1 | PIKJJO_01338 | BAC0465\|znuC/yebM\|sp\|P0A9X1\|ZNUC_EC | 88 | 250 | 30 | 0 | 1 | 250 | 1 | 250 | 2,53E-148 | 450 | 99 | BAC0465\|znuC/yebM\|sp\|P0A9X1\|ZNUC_ECO |
| 18674_chromosome | zraR/hydH | *Phytobacter diazotrophicus* | Pd-PT1 | PIKJJO_01235 | BAC0467\|zraR/hydH\|sp\|P14375\|ZRAR_ECO | 83.296 | 443 | 72 | 1 | 1 | 443 | 1 | 441 | 0 | 745 | 100 | BAC0467\|zraR/hydH\|sp\|P14375\|ZRAR_ECOL |
| 18674_chromosome | zupT/ygiE | *Phytobacter diazotrophicus* | Pd-PT1 | PIKJJO_01590 | BAC0469\|zupT/ygiE\|sp\|P0A8H3\|ZUPT_ECO | 88.803 | 259 | 27 | 1 | 1 | 259 | 1 | 257 | 9,00E-142 | 431 | 100 | BAC0469\|zupT/ygiE\|sp\|P0A8H3\|ZUPT_ECOL |
| 18674_chromosome | zur/yjbK | *Phytobacter diazotrophicus* | Pd-PT1 | PIKJJO_03371 | BAC0470\|zur/yjbK\|sp\|P0AC51\|ZUR_ECOLI | 88.304 | 171 | 20 | 0 | 1 | 171 | 1 | 171 | 2.17e-114 | 317 | 100 | BAC0470\|zur/yjbK\|sp\|P0AC51\|ZUR_ECOLI |
| 18681_chromosome | acrA | *Phytobacter diazotrophicus* | Pd-PT1 | OCCKKE_04381 | BAC0005\|acrA\|sp\|P0AE06\|ACRA_ECOLI | 84.171 | 398 | 62 | 1 | 1 | 398 | 1 | 397 | 0 | 642 | 100 | BAC0005\|acrA\|sp\|P0AE06\|ACRA_ECOLI |
| 18681_chromosome | acrB | *Phytobacter diazotrophicus* | Pd-PT1 | OCCKKE_04382 | BAC0006\|acrB\|sp\|P31224\|ACRB_ECOLI | 89.228 | 1049 | 113 | 0 | 1 | 1049 | 1 | 1049 | 0 | 1907 | 100 | BAC0006\|acrB\|sp\|P31224\|ACRB_ECOLI |
| 18681_chromosome | acrD | *Phytobacter diazotrophicus* | Pd-PT1 | OCCKKE_01453 | BAC0563\|acrD\|tr\|Q8ZN77\|Q8ZN77_SALTY | 90.725 | 1035 | 96 | 0 | 1 | 1035 | 1 | 1035 | 0 | 1945 | 99 | BAC0563\|acrD\|tr\|Q8ZN77\|Q8ZN77_SALTY |
| 18681_chromosome | actP/yjcG | *Phytobacter diazotrophicus* | Pd-PT1 | OCCKKE_05236 | BAC0564\|actP/yjcG\|sp\|P32705\|ACTP_ECOL | 90.71 | 549 | 51 | 0 | 1 | 549 | 1 | 549 | 0 | 1009 | 100 | BAC0564\|actP/yjcG\|sp\|P32705\|ACTP_ECOLI |
| 18681_chromosome | arsB | *Phytobacter diazotrophicus* | Pd-PT1 | OCCKKE_03043 | BAC0577\|arsB\|sp\|P74985\|ARSB_YEREN | 90.443 | 429 | 41 | 0 | 1 | 429 | 1 | 429 | 0 | 769 | 100 | BAC0577\|arsB\|sp\|P74985\|ARSB_YEREN |
| 18681_chromosome | arsC | *Phytobacter diazotrophicus* | Pd-PT1 | OCCKKE_02512 | BAC0584\|arsC\|sp\|O50595\|ARSC_ACIMA | 92.199 | 141 | 11 | 0 | 1 | 141 | 1 | 141 | 3,26E-80 | 269 | 100 | BAC0584\|arsC\|sp\|O50595\|ARSC_ACIMA |
| 18681_chromosome | arsC | *Phytobacter diazotrophicus* | Pd-PT1 | OCCKKE_03044 | BAC0584\|arsC\|sp\|O50595\|ARSC_ACIMA | 83.688 | 141 | 23 | 0 | 1 | 141 | 1 | 141 | 3,01E-75 | 256 | 100 | BAC0584\|arsC\|sp\|O50595\|ARSC_ACIMA |
| 18681_chromosome | arsH | *Phytobacter diazotrophicus* | Pd-PT1 | OCCKKE_03041 | BAC0034\|arsH\|tr\|E8PS81\|E8PS81_YERPE | 92.241 | 232 | 18 | 0 | 1 | 232 | 1 | 232 | 7,10E-150 | 450 | 100 | BAC0034\|arsH\|tr\|E8PS81\|E8PS81_YERPE |
| 18681_chromosome | arsR | *Phytobacter diazotrophicus* | Pd-PT1 | OCCKKE_03042 | BAC0588\|arsR\|tr\|P74986\|P74986_YEREN | 82.178 | 101 | 17 | 1 | 1 | 100 | 1 | 101 | 9.43e-59 | 172 | 94 | BAC0588\|arsR\|tr\|P74986\|P74986_YEREN |
| 18681_chromosome | baeR | *Phytobacter diazotrophicus* | Pd-PT1 | OCCKKE_01790 | BAC0039\|baeR\|sp\|P69228\|BAER_ECOLI | 93.75 | 240 | 15 | 0 | 1 | 240 | 1 | 240 | 7,63E-154 | 461 | 100 | BAC0039\|baeR\|sp\|P69228\|BAER_ECOLI |
| 18681_chromosome | bcr | *Phytobacter diazotrophicus* | Pd-PT1 | OCCKKE_01683 | BAC0041\|bcr\|sp\|P28246\|BCR_ECOLI | 85.859 | 396 | 56 | 0 | 1 | 396 | 1 | 396 | 0 | 662 | 99 | BAC0041\|bcr\|sp\|P28246\|BCR_ECOLI |
| 18681_chromosome | bhsA/ycfR/com | *Phytobacter diazotrophicus* | Pd-PT1 | OCCKKE_02167 | BAC0049\|bhsA/ycfR/comC\|sp\|P0AB40\|BHSA | 81.176 | 85 | 16 | 0 | 1 | 85 | 1 | 85 | 2,21E-31 | 141 | 100 | BAC0049\|bhsA/ycfR/comC\|sp\|P0AB40\|BHSA_ |
| 18681_chromosome | copA | *Phytobacter diazotrophicus* | Pd-PT1 | OCCKKE_04359 | BAC0725\|copA\|sp\|Q59385\|COPA_ECOLI | 85.252 | 834 | 122 | 1 | 1 | 833 | 1 | 834 | 0 | 1394 | 100 | BAC0725\|copA\|sp\|Q59385\|COPA_ECOLI |
| 18681_chromosome | corA | *Phytobacter diazotrophicus* | Pd-PT1 | OCCKKE_05409 | BAC0641\|corA\|sp\|P0A2R8\|CORA_SALTY | 95.253 | 316 | 15 | 0 | 1 | 316 | 1 | 316 | 0 | 616 | 100 | BAC0641\|corA\|sp\|P0A2R8\|CORA_SALTY |
| 18681_chromosome | corC | *Phytobacter diazotrophicus* | Pd-PT1 | OCCKKE_03996 | BAC0088\|corC\|sp\|P0A2L3\|CORC_SALTY | 93.836 | 292 | 17 | 1 | 1 | 291 | 1 | 292 | 0 | 529 | 100 | BAC0088\|corC\|sp\|P0A2L3\|CORC_SALTY |
| 18681_chromosome | corD | *Phytobacter diazotrophicus* | Pd-PT1 | OCCKKE_04804 | BAC0644\|corD\|sp\|Q56017\|APAG_SALTY | 84.8 | 125 | 19 | 0 | 1 | 125 | 1 | 125 | 2.34e-77 | 220 | 100 | BAC0644\|corD\|sp\|Q56017\|APAG_SALTY |
| 18681_chromosome | cpxA | *Phytobacter diazotrophicus* | Pd-PT1 | OCCKKE_05530 | BAC0532\|cpxA\|tr\|C4WZK5\|C4WZK5_KLEPN | 94.53 | 457 | 25 | 0 | 1 | 457 | 1 | 457 | 0 | 822 | 100 | BAC0532\|cpxA\|tr\|C4WZK5\|C4WZK5_KLEPN |
| 18681_chromosome | cpxR | *Phytobacter diazotrophicus* | Pd-PT1 | OCCKKE_05529 | BAC0533\|cpxR\|tr\|C4WZK6\|C4WZK6_KLEPN | 96.121 | 232 | 9 | 0 | 1 | 232 | 1 | 232 | 4.62e-155 | 425 | 100 | BAC0533\|cpxR\|tr\|C4WZK6\|C4WZK6_KLEPN |
| 18681_chromosome | cueR/ybbI | *Phytobacter diazotrophicus* | Pd-PT1 | OCCKKE_04317 | BAC0105\|cueR/ybbI\|sp\|P0A9G4\|CUER_ECO | 84.328 | 134 | 21 | 0 | 1 | 134 | 1 | 134 | 2.71e-86 | 243 | 97 | BAC0105\|cueR/ybbI\|sp\|P0A9G4\|CUER_ECOL |
| 18681_chromosome | cutA | *Phytobacter diazotrophicus* | Pd-PT1 | OCCKKE_05148 | BAC0113\|cutA\|sp\|P69488\|CUTA_ECOLI | 80.392 | 102 | 20 | 0 | 6 | 107 | 11 | 112 | 8.94e-61 | 177 | 95 | BAC0113\|cutA\|sp\|P69488\|CUTA_ECOLI |
| 18681_chromosome | cutE/lnt | *Phytobacter diazotrophicus* | Pd-PT1 | OCCKKE_03997 | BAC0115\|cutE/lnt\|sp\|P23930\|LNT_ECOLI | 83.398 | 512 | 85 | 0 | 1 | 512 | 1 | 512 | 0 | 882 | 100 | BAC0115\|cutE/lnt\|sp\|P23930\|LNT_ECOLI |
| 18681_chromosome | dsbA | *Phytobacter diazotrophicus* | Pd-PT1 | OCCKKE_05590 | BAC0136\|dsbA\|sp\|P0AEG4\|DSBA_ECOLI | 80.769 | 208 | 39 | 1 | 1 | 207 | 1 | 208 | 3,51E-114 | 360 | 100 | BAC0136\|dsbA\|sp\|P0AEG4\|DSBA_ECOLI |
| 18681_chromosome | dsbB | *Phytobacter diazotrophicus* | Pd-PT1 | OCCKKE_03327 | BAC0137\|dsbB\|sp\|P0A6M2\|DSBB_ECOLI | 82.955 | 176 | 30 | 0 | 1 | 176 | 1 | 176 | 1.18e-112 | 313 | 100 | BAC0137\|dsbB\|sp\|P0A6M2\|DSBB_ECOLI |
| 18681_chromosome | dsbC | *Phytobacter diazotrophicus* | Pd-PT1 | OCCKKE_00951 | BAC0138\|dsbC\|sp\|P0AEG6\|DSBC_ECOLI | 82.278 | 237 | 41 | 1 | 1 | 237 | 1 | 236 | 5,42E-135 | 412 | 100 | BAC0138\|dsbC\|sp\|P0AEG6\|DSBC_ECOLI |
| 18681_chromosome | emmdR | *Phytobacter diazotrophicus* | Pd-PT1 | OCCKKE_01918 | BAC0146\|emmdR\|tr\|D5CJ69\|D5CJ69_ENTC | 89.542 | 459 | 48 | 0 | 1 | 459 | 1 | 459 | 0 | 825 | 99 | BAC0146\|emmdR\|tr\|D5CJ69\|D5CJ69_ENTCC |
| 18681_chromosome | emrA | *Phytobacter diazotrophicus* | Pd-PT1 | OCCKKE_01219 | BAC0147\|emrA\|sp\|P27303\|EMRA_ECOLI | 83.077 | 390 | 66 | 0 | 1 | 390 | 1 | 390 | 0 | 659 | 100 | BAC0147\|emrA\|sp\|P27303\|EMRA_ECOLI |
| 18681_chromosome | emrB | *Phytobacter diazotrophicus* | Pd-PT1 | OCCKKE_01218 | BAC0148\|emrB\|sp\|P0AEJ0\|EMRB_ECOLI | 94.024 | 502 | 30 | 0 | 1 | 502 | 1 | 502 | 0 | 939 | 98 | BAC0148\|emrB\|sp\|P0AEJ0\|EMRB_ECOLI |
| 18681_chromosome | emrD | *Phytobacter diazotrophicus* | Pd-PT1 | OCCKKE_00027 | BAC0149\|emrD\|sp\|P31442\|EMRD_ECOLI | 82.308 | 390 | 69 | 0 | 1 | 390 | 1 | 390 | 0 | 566 | 94 | BAC0149\|emrD\|sp\|P31442\|EMRD_ECOLI |
| 18681_chromosome | emrR | *Phytobacter diazotrophicus* | Pd-PT1 | OCCKKE_01220 | BAC0559\|emrR\|sp\|P0ACR9\|MPRA_ECOLI | 91.429 | 175 | 15 | 0 | 1 | 175 | 1 | 175 | 1,52E-105 | 335 | 99 | BAC0559\|emrR\|sp\|P0ACR9\|MPRA_ECOLI |
| 18681_chromosome | fabI | *Phytobacter diazotrophicus* | Pd-PT1 | OCCKKE_02613 | BAC0156\|fabI\|sp\|P0AEK4\|FABI_ECOLI | 93.893 | 262 | 16 | 0 | 1 | 262 | 1 | 262 | 0 | 510 | 100 | BAC0156\|fabI\|sp\|P0AEK4\|FABI_ECOLI |
| 18681_chromosome | fieF/yiip | *Phytobacter diazotrophicus* | Pd-PT1 | OCCKKE_05527 | BAC0167\|fieF/yiip\|sp\|P69380\|FIEF_ECOLI | 88.356 | 292 | 34 | 0 | 1 | 292 | 1 | 292 | 0 | 516 | 99 | BAC0167\|fieF/yiip\|sp\|P69380\|FIEF_ECOLI |
| 18681_chromosome | glpF | *Phytobacter diazotrophicus* | Pd-PT1 | OCCKKE_05514 | BAC0181\|glpF\|sp\|P0AER0\|GLPF_ECOLI | 89.362 | 282 | 29 | 1 | 1 | 282 | 1 | 281 | 0 | 515 | 100 | BAC0181\|glpF\|sp\|P0AER0\|GLPF_ECOLI |
| 18681_chromosome | ibpA | *Phytobacter diazotrophicus* | Pd-PT1 | OCCKKE_00017 | BAC0194\|ibpA\|sp\|P0C054\|IBPA_ECOLI | 94.161 | 137 | 8 | 0 | 1 | 137 | 1 | 137 | 9,34E-80 | 265 | 100 | BAC0194\|ibpA\|sp\|P0C054\|IBPA_ECOLI |
| 18681_chromosome | ibpB | *Phytobacter diazotrophicus* | Pd-PT1 | OCCKKE_00018 | BAC0195\|ibpB\|sp\|P0C058\|IBPB_ECOLI | 80.986 | 142 | 27 | 0 | 1 | 142 | 1 | 142 | 2,54E-70 | 244 | 100 | BAC0195\|ibpB\|sp\|P0C058\|IBPB_ECOLI |
| 18681_chromosome | iclR | *Phytobacter diazotrophicus* | Pd-PT1 | OCCKKE_05308 | BAC0196\|iclR\|sp\|P16528\|ICLR_ECOLI | 87.591 | 274 | 34 | 0 | 1 | 274 | 1 | 274 | 0 | 497 | 99 | BAC0196\|iclR\|sp\|P16528\|ICLR_ECOLI |
| 18681_chromosome | kexD | *Phytobacter diazotrophicus* | Pd-PT1 | OCCKKE_02434 | BAC0492\|kexD\|tr\|A6TA71\|A6TA71_KLEP7 | 85.921 | 1037 | 146 | 0 | 1 | 1037 | 1 | 1037 | 0 | 1835 | 99 | BAC0492\|kexD\|tr\|A6TA71\|A6TA71_KLEP7 |
| 18681_chromosome | kpnE | *Phytobacter diazotrophicus* | Pd-PT1 | OCCKKE_02532 | BAC0476\|kpnE\|tr\|C4X7Z3\|C4X7Z3_KLEPN | 81.667 | 120 | 22 | 0 | 1 | 120 | 1 | 120 | 1.63e-65 | 189 | 100 | BAC0476\|kpnE\|tr\|C4X7Z3\|C4X7Z3_KLEPN |
| 18681_chromosome | kpnF | *Phytobacter diazotrophicus* | Pd-PT1 | OCCKKE_02533 | BAC0477\|kpnF\|tr\|C4X7Z4\|C4X7Z4_KLEPN | 83.486 | 109 | 18 | 0 | 1 | 109 | 1 | 109 | 6.4e-63 | 182 | 100 | BAC0477\|kpnF\|tr\|C4X7Z4\|C4X7Z4_KLEPN |
| 18681_chromosome | kpnO | *Phytobacter diazotrophicus* | Pd-PT1 | OCCKKE_01664 | BAC0529\|kpnO\|tr\|C4XBC3\|C4XBC3_KLEPN | 82.133 | 375 | 55 | 3 | 1 | 373 | 1 | 365 | 0 | 605 | 100 | BAC0529\|kpnO\|tr\|C4XBC3\|C4XBC3_KLEPN |
| 18681_chromosome | marA | *Phytobacter diazotrophicus* | Pd-PT1 | OCCKKE_02930 | BAC0560\|marA\|sp\|P0ACH5\|MARA_ECOLI | 92.126 | 127 | 10 | 0 | 1 | 127 | 1 | 127 | 2,63E-71 | 245 | 100 | BAC0560\|marA\|sp\|P0ACH5\|MARA_ECOLI |
| 18681_chromosome | marR | *Phytobacter diazotrophicus* | Pd-PT1 | OCCKKE_02929 | BAC0561\|marR\|sp\|P27245\|MARR_ECOLI | 86.806 | 144 | 19 | 0 | 11 | 154 | 1 | 144 | 8.17e-94 | 263 | 94 | BAC0561\|marR\|sp\|P27245\|MARR_ECOLI |
| 18681_chromosome | mdfA/cmr | *Phytobacter diazotrophicus* | Pd-PT1 | OCCKKE_03795 | BAC0208\|mdfA/cmr\|sp\|P0AEY8\|MDFA_ECO | 87.286 | 409 | 52 | 0 | 1 | 409 | 1 | 409 | 0 | 716 | 99 | BAC0208\|mdfA/cmr\|sp\|P0AEY8\|MDFA_ECOL |
| 18681_chromosome | mdtB/yegN | *Phytobacter diazotrophicus* | Pd-PT1 | OCCKKE_01794 | BAC0211\|mdtB/yegN\|sp\|P76398\|MDTB_ECO | 90.192 | 1040 | 102 | 0 | 1 | 1040 | 1 | 1040 | 0 | 1837 | 100 | BAC0211\|mdtB/yegN\|sp\|P76398\|MDTB_ECOL |
| 18681_chromosome | mdtC/yegO | *Phytobacter diazotrophicus* | Pd-PT1 | OCCKKE_01793 | BAC0212\|mdtC/yegO\|sp\|P76399\|MDTC_ECO | 89.561 | 1025 | 107 | 0 | 1 | 1025 | 1 | 1025 | 0 | 1819 | 100 | BAC0212\|mdtC/yegO\|sp\|P76399\|MDTC_ECO |
| 18681_chromosome | mdtG/yceE | *Phytobacter diazotrophicus* | Pd-PT1 | OCCKKE_02104 | BAC0215\|mdtG/yceE\|sp\|P25744\|MDTG_ECO | 83.168 | 404 | 68 | 0 | 2 | 405 | 5 | 408 | 0 | 660 | 99 | BAC0215\|mdtG/yceE\|sp\|P25744\|MDTG_ECO |
| 18681_chromosome | mdtK/ydhE | *Phytobacter diazotrophicus* | Pd-PT1 | OCCKKE_02332 | BAC0218\|mdtK/ydhE\|sp\|P37340\|MDTK_ECO | 89.278 | 457 | 49 | 0 | 1 | 457 | 1 | 457 | 0 | 814 | 100 | BAC0218\|mdtK/ydhE\|sp\|P37340\|MDTK_ECOL |
| 18681_chromosome | mgtA | *Phytobacter diazotrophicus* | Pd-PT1 | OCCKKE_05020 | BAC0087\|mgtA\|sp\|P0ABB8\|ATMA_ECOLI | 85.128 | 901 | 131 | 1 | 1 | 901 | 1 | 898 | 0 | 1600 | 100 | BAC0087\|mgtA\|sp\|P0ABB8\|ATMA_ECOLI |
| 18681_chromosome | mntH/yfeP | *Phytobacter diazotrophicus* | Pd-PT1 | OCCKKE_01494 | BAC0251\|mntH/yfeP\|sp\|P0A769\|MNTH_ECO | 90.291 | 412 | 40 | 0 | 1 | 412 | 1 | 412 | 0 | 731 | 100 | BAC0251\|mntH/yfeP\|sp\|P0A769\|MNTH_ECOL |
| 18681_chromosome | mntP/yebN | *Phytobacter diazotrophicus* | Pd-PT1 | OCCKKE_03354 | BAC0252\|mntP/yebN\|sp\|P76264\|MNTP_ECO | 82.796 | 186 | 32 | 0 | 1 | 186 | 1 | 186 | 2.72e-113 | 316 | 99 | BAC0252\|mntP/yebN\|sp\|P76264\|MNTP_ECO |
| 18681_chromosome | mntR | *Phytobacter diazotrophicus* | Pd-PT1 | OCCKKE_03855 | BAC0253\|mntR\|sp\|P0A9F1\|MNTR_ECOLI | 89.542 | 153 | 15 | 1 | 1 | 152 | 1 | 153 | 6,73E-81 | 269 | 97 | BAC0253\|mntR\|sp\|P0A9F1\|MNTR_ECOLI |
| 18681_chromosome | modA | *Phytobacter diazotrophicus* | Pd-PT1 | OCCKKE_03913 | BAC0609\|modA\|sp\|P37329\|MODA_ECOLI | 83.529 | 255 | 42 | 0 | 1 | 255 | 1 | 255 | 6.3e-160 | 439 | 99 | BAC0609\|modA\|sp\|P37329\|MODA_ECOLI |
| 18681_chromosome | modB | *Phytobacter diazotrophicus* | Pd-PT1 | OCCKKE_03912 | BAC0610\|modB\|sp\|P0AF01\|MODB_ECOLI | 91.703 | 229 | 19 | 0 | 1 | 229 | 1 | 229 | 1.23e-140 | 388 | 100 | BAC0610\|modB\|sp\|P0AF01\|MODB_ECOLI |
| 18681_chromosome | modC | *Phytobacter diazotrophicus* | Pd-PT1 | OCCKKE_03911 | BAC0611\|modC\|sp\|P09833\|MODC_ECOLI | 85.795 | 352 | 50 | 0 | 1 | 352 | 1 | 352 | 0 | 583 | 100 | BAC0611\|modC\|sp\|P09833\|MODC_ECOLI |
| 18681_chromosome | modE | *Phytobacter diazotrophicus* | Pd-PT1 | OCCKKE_03916 | BAC0608\|modE\|sp\|P0A9G8\|MODE_ECOLI | 82.061 | 262 | 47 | 0 | 1 | 262 | 1 | 262 | 1.69e-141 | 393 | 100 | BAC0608\|modE\|sp\|P0A9G8\|MODE_ECOLI |
| 18681_chromosome | nfsA | *Phytobacter diazotrophicus* | Pd-PT1 | OCCKKE_03779 | BAC0540\|nfsA\|sp\|P17117\|NFSA_ECOLI | 81.667 | 240 | 44 | 0 | 1 | 240 | 1 | 240 | 3,13E-128 | 398 | 100 | BAC0540\|nfsA\|sp\|P17117\|NFSA_ECOLI |
| 18681_chromosome | nikA | *Phytobacter diazotrophicus* | Pd-PT1 | OCCKKE_00321 | BAC0270\|nikA\|sp\|P33590\|NIKA_ECOLI | 80.88 | 523 | 100 | 0 | 1 | 523 | 2 | 524 | 0 | 899 | 100 | BAC0270\|nikA\|sp\|P33590\|NIKA_ECOLI |
| 18681_chromosome | nikB | *Phytobacter diazotrophicus* | Pd-PT1 | OCCKKE_00320 | BAC0271\|nikB\|sp\|P33591\|NIKB_ECOLI | 84.076 | 314 | 50 | 0 | 1 | 314 | 1 | 314 | 0 | 548 | 100 | BAC0271\|nikB\|sp\|P33591\|NIKB_ECOLI |
| 18681_chromosome | nikC | *Phytobacter diazotrophicus* | Pd-PT1 | OCCKKE_00319 | BAC0272\|nikC\|sp\|P0AFA9\|NIKC_ECOLI | 84.477 | 277 | 43 | 0 | 1 | 277 | 1 | 277 | 5.59e-163 | 449 | 100 | BAC0272\|nikC\|sp\|P0AFA9\|NIKC_ECOLI |
| 18681_chromosome | nikR | *Phytobacter diazotrophicus* | Pd-PT1 | OCCKKE_00316 | BAC0275\|nikR\|sp\|P0A6Z6\|NIKR_ECOLI | 81.818 | 132 | 24 | 0 | 1 | 132 | 1 | 132 | 2.55e-68 | 198 | 89 | BAC0275\|nikR\|sp\|P0A6Z6\|NIKR_ECOLI |
| 18681_chromosome | oqxA | *Phytobacter diazotrophicus* | Pd-PT1 | OCCKKE_03218 | BAC0294\|oqxA\|tr\|Q69HW3\|Q69HW3_ECOL | 90.537 | 391 | 37 | 0 | 1 | 391 | 1 | 391 | 0 | 684 | 100 | BAC0294\|oqxA\|tr\|Q69HW3\|Q69HW3_ECOLX |
| 18681_chromosome | oqxB | *Phytobacter diazotrophicus* | Pd-PT1 | OCCKKE_03219 | BAC0295\|oqxB\|tr\|Q69HW2\|Q69HW2_ECOL | 96.952 | 1050 | 32 | 0 | 1 | 1050 | 1 | 1050 | 0 | 2056 | 100 | BAC0295\|oqxB\|tr\|Q69HW2\|Q69HW2_ECOLX |
| 18681_chromosome | ostA/lptD | *Phytobacter diazotrophicus* | Pd-PT1 | OCCKKE_04800 | BAC0296\|ostA/lptD\|sp\|P31554\|LPTD_ECOLI | 82.398 | 784 | 134 | 3 | 9 | 788 | 1 | 784 | 0 | 1366 | 99 | BAC0296\|ostA/lptD\|sp\|P31554\|LPTD_ECOLI |
| 18681_chromosome | oxyRkp | *Phytobacter diazotrophicus* | Pd-PT1 | OCCKKE_05477 | BAC0536\|oxyRkp\|tr\|C4WZN6\|C4WZN6_KLE | 97.705 | 305 | 7 | 0 | 1 | 305 | 1 | 305 | 0 | 611 | 100 | BAC0536\|oxyRkp\|tr\|C4WZN6\|C4WZN6_KLEP |
| 18681_chromosome | pcoA | *Phytobacter diazotrophicus* | Pd-PT1 | OCCKKE_02039 | BAC0303\|pcoA\|sp\|Q47452\|PCOA_ECOLX | 100 | 605 | 0 | 0 | 1 | 605 | 1 | 605 | 0 | 1255 | 100 | BAC0303\|pcoA\|sp\|Q47452\|PCOA_ECOLX |
| 18681_chromosome | pcoB | *Phytobacter diazotrophicus* | Pd-PT1 | OCCKKE_02040 | BAC0304\|pcoB\|sp\|Q47453\|PCOB_ECOLX | 100 | 296 | 0 | 0 | 3 | 298 | 1 | 296 | 0 | 609 | 99 | BAC0304\|pcoB\|sp\|Q47453\|PCOB_ECOLX |
| 18681_chromosome | pcoC | *Phytobacter diazotrophicus* | Pd-PT1 | OCCKKE_02041 | BAC0305\|pcoC\|sp\|Q47454\|PCOC_ECOLX | 100 | 126 | 0 | 0 | 1 | 126 | 1 | 126 | 1,04E-75 | 256 | 100 | BAC0305\|pcoC\|sp\|Q47454\|PCOC_ECOLX |
| 18681_chromosome | pcoD | *Phytobacter diazotrophicus* | Pd-PT1 | OCCKKE_02042 | BAC0306\|pcoD\|sp\|Q47455\|PCOD_ECOLX | 99.676 | 309 | 1 | 0 | 1 | 309 | 1 | 309 | 0 | 611 | 100 | BAC0306\|pcoD\|sp\|Q47455\|PCOD_ECOLX |
| 18681_chromosome | pcoE | *Phytobacter diazotrophicus* | Pd-PT1 | OCCKKE_02045 | BAC0307\|pcoE\|sp\|Q47459\|PCOE_ECOLX | 90.972 | 144 | 13 | 0 | 1 | 144 | 1 | 144 | 1.94e-83 | 237 | 100 | BAC0307\|pcoE\|sp\|Q47459\|PCOE_ECOLX |
| 18681_chromosome | pcoR | *Phytobacter diazotrophicus* | Pd-PT1 | OCCKKE_02043 | BAC0308\|pcoR\|sp\|Q47456\|PCOR_ECOLX | 99.558 | 226 | 1 | 0 | 1 | 226 | 1 | 226 | 4.31e-167 | 455 | 100 | BAC0308\|pcoR\|sp\|Q47456\|PCOR_ECOLX |
| 18681_chromosome | pcoS | *Phytobacter diazotrophicus* | Pd-PT1 | OCCKKE_02044 | BAC0309\|pcoS\|sp\|Q47457\|PCOS_ECOLX | 98.712 | 466 | 6 | 0 | 1 | 466 | 1 | 466 | 0 | 945 | 100 | BAC0309\|pcoS\|sp\|Q47457\|PCOS_ECOLX |
| 18681_chromosome | phoB | *Phytobacter diazotrophicus* | Pd-PT1 | OCCKKE_02185 | BAC0530\|phoB\|tr\|C4X6T6\|C4X6T6_KLEPN | 90.991 | 222 | 20 | 0 | 1 | 222 | 15 | 236 | 3,26E-136 | 417 | 99 | BAC0530\|phoB\|tr\|C4X6T6\|C4X6T6_KLEPN |
| 18681_chromosome | phoR | *Phytobacter diazotrophicus* | Pd-PT1 | OCCKKE_02184 | BAC0531\|phoR\|tr\|C4X6T5\|C4X6T5_KLEPN | 81.59 | 478 | 87 | 1 | 1 | 477 | 5 | 482 | 0 | 827 | 99 | BAC0531\|phoR\|tr\|C4X6T5\|C4X6T5_KLEPN |
| 18681_chromosome | pitA | *Phytobacter diazotrophicus* | Pd-PT1 | OCCKKE_00269 | BAC0312\|pitA\|sp\|P0AFJ7\|PITA_ECOLI | 85.972 | 499 | 69 | 1 | 1 | 498 | 1 | 499 | 0 | 845 | 100 | BAC0312\|pitA\|sp\|P0AFJ7\|PITA_ECOLI |
| 18681_chromosome | pstA | *Phytobacter diazotrophicus* | Pd-PT1 | OCCKKE_05631 | BAC0315\|pstA\|sp\|P07654\|PSTA_ECOLI | 91.525 | 295 | 25 | 0 | 1 | 295 | 1 | 295 | 0 | 544 | 100 | BAC0315\|pstA\|sp\|P07654\|PSTA_ECOLI |
| 18681_chromosome | pstB | *Phytobacter diazotrophicus* | Pd-PT1 | OCCKKE_05632 | BAC0316\|pstB\|sp\|P0AAH0\|PSTB_ECOLI | 97.276 | 257 | 7 | 0 | 1 | 257 | 1 | 257 | 0 | 526 | 100 | BAC0316\|pstB\|sp\|P0AAH0\|PSTB_ECOLI |
| 18681_chromosome | pstC | *Phytobacter diazotrophicus* | Pd-PT1 | OCCKKE_05630 | BAC0317\|pstC\|sp\|P0AGH8\|PSTC_ECOLI | 94.984 | 319 | 16 | 0 | 1 | 319 | 1 | 319 | 0 | 594 | 100 | BAC0317\|pstC\|sp\|P0AGH8\|PSTC_ECOLI |
| 18681_chromosome | pstS | *Phytobacter diazotrophicus* | Pd-PT1 | OCCKKE_05629 | BAC0318\|pstS\|sp\|P0AG82\|PSTS_ECOLI | 87.861 | 346 | 42 | 0 | 1 | 346 | 1 | 346 | 0 | 602 | 100 | BAC0318\|pstS\|sp\|P0AG82\|PSTS_ECOLI |
| 18681_chromosome | rcnR/yohL | *Phytobacter diazotrophicus* | Pd-PT1 | OCCKKE_01343 | BAC0332\|rcnR/yohL\|sp\|P64530\|RCNR_ECO | 87.778 | 90 | 11 | 0 | 1 | 90 | 1 | 90 | 2,23E-39 | 161 | 100 | BAC0332\|rcnR/yohL\|sp\|P64530\|RCNR_ECOL |
| 18681_chromosome | robA | *Phytobacter diazotrophicus* | Pd-PT1 | OCCKKE_04876 | BAC0334\|robA\|sp\|P0ACI0\|ROB_ECOLI | 81.315 | 289 | 54 | 0 | 1 | 289 | 1 | 289 | 2,26E-164 | 494 | 100 | BAC0334\|robA\|sp\|P0ACI0\|ROB_ECOLI |

| | | | | | | | | | | | | | | | | | | |
|---|---|---|---|---|---|---|---|---|---|---|---|---|---|---|---|---|---|---|
| 18681_chromosome | rpoS | *Phytobacter diazotrophicus* | Pd-PT1 | | OCCKKE_01125 | BAC0335\|rpoS\|sp\|P35540\|RPOS_SHIFL | 98.788 | 330 | 4 | 0 | 1 | 330 | 1 | 330 | 0 | 652 | 100 | BAC0335\|rpoS\|sp\|P35540\|RPOS_SHIFL |
| 18681_chromosome | silA | *Phytobacter diazotrophicus* | Pd-PT1 | | OCCKKE_02032 | BAC0341\|silA\|sp\|Q9ZHC9\|SILA_SALTM | 99.332 | 1048 | 7 | 0 | 1 | 1048 | 1 | 1048 | 0 | 2106 | 100 | BAC0341\|silA\|sp\|Q9ZHC9\|SILA_SALTM |
| 18681_chromosome | silB | *Phytobacter diazotrophicus* | Pd-PT1 | | OCCKKE_02031 | BAC0342\|silB\|sp\|Q9ZHD0\|SILB_SALTM | 96.279 | 430 | 16 | 0 | 1 | 430 | 1 | 430 | 0 | 858 | 100 | BAC0342\|silB\|sp\|Q9ZHD0\|SILB_SALTM |
| 18681_chromosome | silC | *Phytobacter diazotrophicus* | Pd-PT1 | | OCCKKE_02029 | BAC0343\|silC\|sp\|Q9ZHD2\|SILC_SALTM | 96.746 | 461 | 15 | 0 | 1 | 461 | 1 | 461 | 0 | 908 | 100 | BAC0343\|silC\|sp\|Q9ZHD2\|SILC_SALTM |
| 18681_chromosome | silE | *Phytobacter diazotrophicus* | Pd-PT1 | | OCCKKE_02026 | BAC0344\|silE\|sp\|Q9Z4N3\|SILE_SALTM | 80.42 | 143 | 28 | 0 | 1 | 143 | 1 | 143 | 1.19e-84 | 239 | 100 | BAC0344\|silE\|sp\|Q9Z4N3\|SILE_SALTM |
| 18681_chromosome | silF | *Phytobacter diazotrophicus* | Pd-PT1 | | OCCKKE_02030 | tr\|R4WBT7\|R4WBT7_KLEPN | 97.436 | 117 | 3 | 0 | 1 | 117 | 1 | 117 | 1.37e-82 | 232 | 100 | tr\|R4WBT7\|R4WBT7_KLEPN |
| 18681_chromosome | silP | *Phytobacter diazotrophicus* | Pd-PT1 | | OCCKKE_02034 | BAC0346\|silP\|sp\|Q9ZHC7\|SILP_SALTM | 98.157 | 814 | 14 | 1 | 1 | 813 | 11 | 824 | 0 | 1625 | 100 | BAC0346\|silP\|sp\|Q9ZHC7\|SILP_SALTM |
| 18681_chromosome | silR | *Phytobacter diazotrophicus* | Pd-PT1 | | OCCKKE_02028 | BAC0347\|silR\|sp\|Q9ZHD3\|SILR_SALTM | 92.982 | 228 | 14 | 2 | 1 | 226 | 1 | 228 | 1,07E-136 | 419 | 100 | BAC0347\|silR\|sp\|Q9ZHD3\|SILR_SALTM |
| 18681_chromosome | silS | *Phytobacter diazotrophicus* | Pd-PT1 | | OCCKKE_02027 | BAC0348\|silS\|sp\|Q9ZHD4\|SILS_SALTM | 92.713 | 494 | 32 | 3 | 1 | 490 | 1 | 494 | 0 | 922 | 99 | BAC0348\|silS\|sp\|Q9ZHD4\|SILS_SALTM |
| 18681_chromosome | smdA | *Phytobacter diazotrophicus* | Pd-PT1 | | OCCKKE_04413 | BAC0353\|smdA\|tr\|A7VN01\|A7VN01_SERMA | 81.261 | 587 | 110 | 0 | 1 | 587 | 1 | 587 | 0 | 951 | 100 | BAC0353\|smdA\|tr\|A7VN01\|A7VN01_SERMA |
| 18681_chromosome | sodA | *Phytobacter diazotrophicus* | Pd-PT1 | | OCCKKE_05534 | BAC0368\|sodA\|sp\|P00448\|SODM_ECOLI | 97.087 | 206 | 6 | 0 | 1 | 206 | 1 | 206 | 1,32E-136 | 417 | 100 | BAC0368\|sodA\|sp\|P00448\|SODM_ECOLI |
| 18681_chromosome | sodB | *Phytobacter diazotrophicus* | Pd-PT1 | | OCCKKE_02343 | BAC0707\|sodB\|sp\|P0AGD3\|SODF_ECOLI | 90.674 | 193 | 18 | 0 | 1 | 193 | 1 | 193 | 2,05E-117 | 367 | 100 | BAC0707\|sodB\|sp\|P0AGD3\|SODF_ECOLI |
| 18681_chromosome | soxR | *Phytobacter diazotrophicus* | Pd-PT1 | | OCCKKE_05246 | BAC0370\|soxR\|sp\|P0ACS2\|SOXR_ECOLI | 88.816 | 152 | 17 | 0 | 1 | 152 | 1 | 152 | 7,89E-86 | 281 | 100 | BAC0370\|soxR\|sp\|P0ACS2\|SOXR_ECOLI |
| 18681_chromosome | soxS | *Phytobacter diazotrophicus* | Pd-PT1 | | OCCKKE_05247 | BAC0371\|soxS\|sp\|P0A9E2\|SOXS_ECOLI | 90.476 | 105 | 10 | 0 | 1 | 105 | 1 | 105 | 3.8e-69 | 197 | 98 | BAC0371\|soxS\|sp\|P0A9E2\|SOXS_ECOLI |
| 18681_chromosome | sugE | *Phytobacter diazotrophicus* | Pd-PT1 | | OCCKKE_05133 | BAC0378\|sugE\|sp\|P69937\|SUGE_ECOLI | 87.5 | 104 | 13 | 0 | 1 | 104 | 1 | 104 | 3.32e-59 | 172 | 99 | BAC0378\|sugE\|sp\|P69937\|SUGE_ECOLI |
| 18681_chromosome | tolC | *Phytobacter diazotrophicus* | Pd-PT1 | | OCCKKE_00780 | BAC0393\|tolC\|sp\|P02930\|TOLC_ECOLI | 86.57 | 484 | 61 | 2 | 1 | 480 | 1 | 484 | 0 | 825 | 99 | BAC0393\|tolC\|sp\|P02930\|TOLC_ECOLI |
| 18681_chromosome | ychH | *Phytobacter diazotrophicus* | Pd-PT1 | | OCCKKE_03037 | BAC0434\|ychH\|sp\|P0AB49\|YCHH_ECOLI | 88.043 | 92 | 10 | 1 | 1 | 91 | 1 | 92 | 9,57E-32 | 140 | 100 | BAC0434\|ychH\|sp\|P0AB49\|YCHH_ECOLI |
| 18681_chromosome | yieF | *Phytobacter diazotrophicus* | Pd-PT1 | | OCCKKE_05639 | BAC0541\|yieF\|sp\|P0AGE6\|YIEF_ECOLI | 86.631 | 187 | 25 | 0 | 1 | 187 | 1 | 187 | 2.32e-122 | 338 | 99 | BAC0541\|yieF\|sp\|P0AGE6\|YIEF_ECOLI |
| 18681_chromosome | zntR/yhdM | *Phytobacter diazotrophicus* | Pd-PT1 | | OCCKKE_00491 | BAC0462\|zntR/yhdM\|sp\|P0ACS5\|ZNTR_EC | 86.861 | 137 | 18 | 0 | 1 | 137 | 1 | 137 | 9.85e-90 | 252 | 99 | BAC0462\|zntR/yhdM\|sp\|P0ACS5\|ZNTR_ECO |
| 18681_chromosome | znuB/yebI | *Phytobacter diazotrophicus* | Pd-PT1 | | OCCKKE_03399 | BAC0464\|znuB/yebI\|sp\|P39832\|ZNUB_ECO | 93.103 | 261 | 18 | 0 | 1 | 261 | 1 | 261 | 2,35E-158 | 476 | 100 | BAC0464\|znuB/yebI\|sp\|P39832\|ZNUB_ECOL |
| 18681_chromosome | znuC/yebM | *Phytobacter diazotrophicus* | Pd-PT1 | | OCCKKE_03398 | BAC0465\|znuC/yebM\|sp\|P0A9X1\|ZNUC_EC | 88 | 250 | 30 | 0 | 1 | 250 | 1 | 250 | 2,53E-148 | 450 | 99 | BAC0465\|znuC/yebM\|sp\|P0A9X1\|ZNUC_EC |
| 18681_chromosome | zraR/hydH | *Phytobacter diazotrophicus* | Pd-PT1 | | OCCKKE_05325 | BAC0467\|zraR/hydH\|sp\|P14375\|ZRAR_EC | 83.296 | 443 | 72 | 1 | 1 | 443 | 1 | 441 | 0 | 745 | 100 | BAC0467\|zraR/hydH\|sp\|P14375\|ZRAR_ECOL |
| 18681_chromosome | zupT/ygiE | *Phytobacter diazotrophicus* | Pd-PT1 | | OCCKKE_00776 | BAC0469\|zupT/ygiE\|sp\|P0A8H3\|ZUPT_ECO | 88.803 | 259 | 27 | 1 | 1 | 259 | 1 | 257 | 9,00E-142 | 431 | 100 | BAC0469\|zupT/ygiE\|sp\|P0A8H3\|ZUPT_ECOL |
| 18681_chromosome | zur/yjbK | *Phytobacter diazotrophicus* | Pd-PT1 | | OCCKKE_05267 | BAC0470\|zur/yjbK\|sp\|P0AC51\|ZUR_ECOLI | 88.304 | 171 | 20 | 0 | 1 | 171 | 1 | 171 | 2.17e-114 | 317 | 100 | BAC0470\|zur/yjbK\|sp\|P0AC51\|ZUR_ECOLI |
| 18681_plasmid_1 | merA | *Phytobacter diazotrophicus* | Pd-PT1 | 1 | ECFHFM_0034 | sp\|P94702\|MERA_ENTAG | 99.465 | 561 | 3 | 0 | 1 | 561 | 1 | 561 | 0 | 1131 | 100 | sp\|P94702\|MERA_ENTAG |
| 18681_plasmid_1 | merC | *Phytobacter diazotrophicus* | Pd-PT1 | 1 | ECFHFM_0033 | BAC0664\|merC\|tr\|O66048\|O66048_PSEST | 80.142 | 141 | 28 | 0 | 1 | 141 | 1 | 141 | 2,01E-63 | 226 | 100 | BAC0664\|merC\|tr\|O66048\|O66048_PSEST |
| 18681_plasmid_1 | merD | *Phytobacter diazotrophicus* | Pd-PT1 | 1 | ECFHFM_0035 | sp\|P0A2Q7\|MERD_ENTAG | 100 | 121 | 0 | 0 | 1 | 121 | 1 | 121 | 1.72e-83 | 235 | 100 | sp\|P0A2Q7\|MERD_ENTAG |
| 18681_plasmid_1 | merE | *Phytobacter diazotrophicus* | Pd-PT1 | 1 | ECFHFM_0036 | BAC0672\|merE\|tr\|Q79BE4\|Q79BE4_PSEST | 96.154 | 78 | 3 | 0 | 1 | 78 | 1 | 78 | 2,00E-51 | 150 | 100 | BAC0672\|merE\|tr\|Q79BE4\|Q79BE4_PSEST |
| 18681_plasmid_1 | merP | *Phytobacter diazotrophicus* | Pd-PT1 | 1 | ECFHFM_0032 | sp\|P0A218\|MERP_ENTCL | 100 | 91 | 0 | 0 | 1 | 91 | 1 | 91 | 9,90E-49 | 182 | 100 | sp\|P0A218\|MERP_ENTCL |
| 18681_plasmid_1 | merR | *Phytobacter diazotrophicus* | Pd-PT1 | 1 | ECFHFM_0030 | BAC0689\|merR\|tr\|Q934S8\|Q934S8_THIFE | 88.742 | 151 | 17 | 0 | 1 | 151 | 1 | 151 | 1.76e-98 | 275 | 100 | BAC0689\|merR\|tr\|Q934S8\|Q934S8_THIFE |
| 18681_plasmid_1 | merT | *Phytobacter diazotrophicus* | Pd-PT1 | 1 | ECFHFM_0031 | sp\|P94700\|MERT_ENTAG | 100 | 120 | 0 | 0 | 2 | 121 | 7 | 126 | 2.75e-84 | 237 | 99 | sp\|P94700\|MERT_ENTAG |
| 18681_plasmid_1 | qacEdelta1 | *Phytobacter diazotrophicus* | Pd-PT1 | 1 | ECFHFM_0061 | BAC0323\|qacEdelta1\|tr\|Q7BQY4\|Q7BQY4_ | 100 | 115 | 0 | 0 | 1 | 115 | 1 | 115 | 2,07E-61 | 219 | 100 | BAC0323\|qacEdelta1\|tr\|Q7BQY4\|Q7BQY4_P |
| 18732_plasmid_0 | merC | *Phytobacter diazotrophicus* | Pd-PT1 | 1 | IDDJDJ_0106 | BAC0664\|merC\|tr\|O66048\|O66048_PSEST | 80.142 | 141 | 28 | 0 | 1 | 141 | 1 | 141 | 2,01E-63 | 226 | 100 | BAC0664\|merC\|tr\|O66048\|O66048_PSEST |
| 18732_plasmid_0 | merP | *Phytobacter diazotrophicus* | Pd-PT1 | 1 | IDDJDJ_0105 | sp\|P0A218\|MERP_ENTCL | 100 | 91 | 0 | 0 | 1 | 91 | 1 | 91 | 9,90E-49 | 182 | 100 | sp\|P0A218\|MERP_ENTCL |
| 18732_plasmid_0 | merR | *Phytobacter diazotrophicus* | Pd-PT1 | 1 | IDDJDJ_0103 | BAC0689\|merR\|tr\|Q934S8\|Q934S8_THIFE | 88.742 | 151 | 17 | 0 | 1 | 151 | 1 | 151 | 1.76e-98 | 275 | 100 | BAC0689\|merR\|tr\|Q934S8\|Q934S8_THIFE |
| 18732_plasmid_0 | merT | *Phytobacter diazotrophicus* | Pd-PT1 | 1 | IDDJDJ_0104 | sp\|P94700\|MERT_ENTAG | 100 | 120 | 0 | 0 | 2 | 121 | 7 | 126 | 2.75e-84 | 237 | 99 | sp\|P94700\|MERT_ENTAG |
| 18732_plasmid_1 | merF | *Phytobacter diazotrophicus* | Pd-PT1 | 1 | LAONGI_03 | BAC0228\|merF\|tr\|Q2QCN0\|Q2QCN0_9PSE | 100 | 81 | 0 | 0 | 1 | 81 | 1 | 81 | 8,24E-40 | 159 | 100 | BAC0228\|merF\|tr\|Q2QCN0\|Q2QCN0_9PSED |
| 18732_plasmid_1 | merP | *Phytobacter diazotrophicus* | Pd-PT1 | 1 | LAONGI_04 | sp\|Q51770\|MERP_PSEFL | 100 | 91 | 0 | 0 | 1 | 91 | 1 | 91 | 4.01e-62 | 179 | 100 | sp\|Q51770\|MERP_PSEFL |
| 18732_plasmid_1 | merT | *Phytobacter diazotrophicus* | Pd-PT1 | 1 | LAONGI_05 | sp\|Q51769\|MERT_PSEFL | 99.138 | 116 | 1 | 0 | 1 | 116 | 1 | 116 | 4,95E-63 | 223 | 100 | sp\|Q51769\|MERT_PSEFL |
| 18732_chromosome | acrA | *Phytobacter diazotrophicus* | Pd-PT1 | | AGMOIM_03391 | BAC0005\|acrA\|sp\|P0AE06\|ACRA_ECOLI | 84.171 | 398 | 62 | 1 | 1 | 398 | 1 | 397 | 0 | 642 | 100 | BAC0005\|acrA\|sp\|P0AE06\|ACRA_ECOLI |
| 18732_chromosome | acrB | *Phytobacter diazotrophicus* | Pd-PT1 | | AGMOIM_03390 | BAC0006\|acrB\|sp\|P31224\|ACRB_ECOLI | 89.228 | 1049 | 113 | 0 | 1 | 1049 | 1 | 1049 | 0 | 1907 | 100 | BAC0006\|acrB\|sp\|P31224\|ACRB_ECOLI |
| 18732_chromosome | acrD | *Phytobacter diazotrophicus* | Pd-PT1 | | AGMOIM_01979 | BAC0563\|acrD\|tr\|Q8ZN77\|Q8ZN77_SALTY | 90.725 | 1035 | 96 | 0 | 1 | 1035 | 1 | 1035 | 0 | 1945 | 99 | BAC0563\|acrD\|tr\|Q8ZN77\|Q8ZN77_SALTY |
| 18732_chromosome | actP/yjcG | *Phytobacter diazotrophicus* | Pd-PT1 | | AGMOIM_05089 | BAC0564\|actP/yjcG\|sp\|P32705\|ACTP_ECOL | 90.71 | 549 | 51 | 0 | 1 | 549 | 1 | 549 | 0 | 1009 | 100 | BAC0564\|actP/yjcG\|sp\|P32705\|ACTP_ECOLI |
| 18732_chromosome | arsB | *Phytobacter diazotrophicus* | Pd-PT1 | | AGMOIM_04868 | BAC0577\|arsB\|sp\|P74985\|ARSB_YEREN | 90.443 | 429 | 41 | 0 | 1 | 429 | 1 | 429 | 0 | 769 | 100 | BAC0577\|arsB\|sp\|P74985\|ARSB_YEREN |
| 18732_chromosome | arsC | *Phytobacter diazotrophicus* | Pd-PT1 | | AGMOIM_00095 | BAC0584\|arsC\|sp\|O50595\|ARSC_ACIMA | 92.199 | 141 | 11 | 0 | 1 | 141 | 1 | 141 | 3,26E-80 | 269 | 100 | BAC0584\|arsC\|sp\|O50595\|ARSC_ACIMA |
| 18732_chromosome | arsC | *Phytobacter diazotrophicus* | Pd-PT1 | | AGMOIM_04867 | BAC0584\|arsC\|sp\|O50595\|ARSC_ACIMA | 83.688 | 141 | 23 | 0 | 1 | 141 | 1 | 141 | 3,01E-75 | 256 | 100 | BAC0584\|arsC\|sp\|O50595\|ARSC_ACIMA |
| 18732_chromosome | arsH | *Phytobacter diazotrophicus* | Pd-PT1 | | AGMOIM_04870 | BAC0034\|arsH\|tr\|E8PS81\|E8PS81_YERPE | 92.241 | 232 | 18 | 0 | 1 | 232 | 1 | 232 | 7,10E-150 | 450 | 100 | BAC0034\|arsH\|tr\|E8PS81\|E8PS81_YERPE |
| 18732_chromosome | arsR | *Phytobacter diazotrophicus* | Pd-PT1 | | AGMOIM_04869 | BAC0588\|arsR\|tr\|P74986\|P74986_YEREN | 82.178 | 101 | 17 | 1 | 1 | 100 | 1 | 101 | 9.43e-59 | 172 | 94 | BAC0588\|arsR\|tr\|P74986\|P74986_YEREN |
| 18732_chromosome | baeR | *Phytobacter diazotrophicus* | Pd-PT1 | | AGMOIM_03696 | BAC0039\|baeR\|sp\|P69228\|BAER_ECOLI | 93.75 | 240 | 15 | 0 | 1 | 240 | 1 | 240 | 7,63E-154 | 461 | 100 | BAC0039\|baeR\|sp\|P69228\|BAER_ECOLI |
| 18732_chromosome | bcr | *Phytobacter diazotrophicus* | Pd-PT1 | | AGMOIM_02561 | BAC0041\|bcr\|sp\|P28246\|BCR_ECOLI | 85.859 | 396 | 56 | 0 | 1 | 396 | 1 | 396 | 0 | 662 | 99 | BAC0041\|bcr\|sp\|P28246\|BCR_ECOLI |
| 18732_chromosome | bhsA/ycfR/com | *Phytobacter diazotrophicus* | Pd-PT1 | | AGMOIM_04376 | BAC0049\|bhsA/ycfR/comC\|sp\|P0AB40\|BHSA | 81.176 | 85 | 16 | 0 | 1 | 85 | 1 | 85 | 2,21E-31 | 141 | 100 | BAC0049\|bhsA/ycfR/comC\|sp\|P0AB40\|BHSA_ |
| 18732_chromosome | copA | *Phytobacter diazotrophicus* | Pd-PT1 | | AGMOIM_03470 | BAC0725\|copA\|sp\|Q59385\|COPA_ECOLI | 85.252 | 834 | 122 | 1 | 1 | 833 | 1 | 834 | 0 | 1394 | 100 | BAC0725\|copA\|sp\|Q59385\|COPA_ECOLI |
| 18732_chromosome | corA | *Phytobacter diazotrophicus* | Pd-PT1 | | AGMOIM_04041 | BAC0641\|corA\|sp\|P0A2R8\|CORA_SALTY | 95.253 | 316 | 15 | 0 | 1 | 316 | 1 | 316 | 0 | 616 | 100 | BAC0641\|corA\|sp\|P0A2R8\|CORA_SALTY |
| 18732_chromosome | corC | *Phytobacter diazotrophicus* | Pd-PT1 | | AGMOIM_02464 | BAC0088\|corC\|sp\|P0A2L3\|CORC_SALTY | 93.836 | 292 | 17 | 1 | 1 | 291 | 1 | 292 | 0 | 529 | 100 | BAC0088\|corC\|sp\|P0A2L3\|CORC_SALTY |
| 18732_chromosome | corD | *Phytobacter diazotrophicus* | Pd-PT1 | | AGMOIM_05291 | BAC0644\|corD\|sp\|Q56017\|APAG_SALTY | 84.8 | 125 | 19 | 0 | 1 | 125 | 1 | 125 | 2.34e-77 | 220 | 100 | BAC0644\|corD\|sp\|Q56017\|APAG_SALTY |
| 18732_chromosome | cpxA | *Phytobacter diazotrophicus* | Pd-PT1 | | AGMOIM_04143 | BAC0532\|cpxA\|tr\|C4WZK5\|C4WZK5_KLEPN | 94.53 | 457 | 25 | 0 | 1 | 457 | 1 | 457 | 0 | 822 | 100 | BAC0532\|cpxA\|tr\|C4WZK5\|C4WZK5_KLEPN |
| 18732_chromosome | cpxR | *Phytobacter diazotrophicus* | Pd-PT1 | | AGMOIM_04144 | BAC0533\|cpxR\|tr\|C4WZK6\|C4WZK6_KLEPN | 96.121 | 232 | 9 | 0 | 1 | 232 | 1 | 232 | 4.62e-155 | 425 | 100 | BAC0533\|cpxR\|tr\|C4WZK6\|C4WZK6_KLEPN |
| 18732_chromosome | cueR/ybbI | *Phytobacter diazotrophicus* | Pd-PT1 | | AGMOIM_03512 | BAC0105\|cueR/ybbI\|sp\|P0A9G4\|CUER_EC | 84.328 | 134 | 21 | 0 | 1 | 134 | 1 | 134 | 2.71e-86 | 243 | 97 | BAC0105\|cueR/ybbI\|sp\|P0A9G4\|CUER_ECO |
| 18732_chromosome | cutA | *Phytobacter diazotrophicus* | Pd-PT1 | | AGMOIM_00705 | BAC0113\|cutA\|sp\|P69488\|CUTA_ECOLI | 80.392 | 102 | 20 | 0 | 6 | 107 | 11 | 112 | 8.94e-61 | 177 | 95 | BAC0113\|cutA\|sp\|P69488\|CUTA_ECOLI |
| 18732_chromosome | cutE/lnt | *Phytobacter diazotrophicus* | Pd-PT1 | | AGMOIM_02465 | BAC0115\|cutE/lnt\|sp\|P23930\|LNT_ECOLI | 83.398 | 512 | 85 | 0 | 1 | 512 | 1 | 512 | 0 | 882 | 100 | BAC0115\|cutE/lnt\|sp\|P23930\|LNT_ECOLI |
| 18732_chromosome | dsbA | *Phytobacter diazotrophicus* | Pd-PT1 | | AGMOIM_04083 | BAC0136\|dsbA\|sp\|P0AEG4\|DSBA_ECOLI | 80.769 | 208 | 39 | 1 | 1 | 207 | 1 | 208 | 3,51E-114 | 360 | 100 | BAC0136\|dsbA\|sp\|P0AEG4\|DSBA_ECOLI |
| 18732_chromosome | dsbB | *Phytobacter diazotrophicus* | Pd-PT1 | | AGMOIM_03030 | BAC0137\|dsbB\|sp\|P0A6M2\|DSBB_ECOLI | 82.955 | 176 | 30 | 0 | 1 | 176 | 1 | 176 | 1.18e-112 | 313 | 100 | BAC0137\|dsbB\|sp\|P0A6M2\|DSBB_ECOLI |
| 18732_chromosome | dsbC | *Phytobacter diazotrophicus* | Pd-PT1 | | AGMOIM_02358 | BAC0138\|dsbC\|sp\|P0AEG6\|DSBC_ECOLI | 82.278 | 237 | 41 | 1 | 1 | 237 | 1 | 236 | 5,42E-135 | 412 | 100 | BAC0138\|dsbC\|sp\|P0AEG6\|DSBC_ECOLI |
| 18732_chromosome | emmdR | *Phytobacter diazotrophicus* | Pd-PT1 | | AGMOIM_05531 | BAC0146\|emmdR\|tr\|D5CJ69\|D5CJ69_ENTC | 89.542 | 459 | 48 | 0 | 1 | 459 | 1 | 459 | 0 | 825 | 99 | BAC0146\|emmdR\|tr\|D5CJ69\|D5CJ69_ENTC |
| 18732_chromosome | emrA | *Phytobacter diazotrophicus* | Pd-PT1 | | AGMOIM_04537 | BAC0147\|emrA\|sp\|P27303\|EMRA_ECOLI | 83.077 | 390 | 66 | 0 | 1 | 390 | 1 | 390 | 0 | 659 | 100 | BAC0147\|emrA\|sp\|P27303\|EMRA_ECOLI |
| 18732_chromosome | emrB | *Phytobacter diazotrophicus* | Pd-PT1 | | AGMOIM_04538 | BAC0148\|emrB\|sp\|P0AEJ0\|EMRB_ECOLI | 94.024 | 502 | 30 | 0 | 1 | 502 | 1 | 502 | 0 | 939 | 98 | BAC0148\|emrB\|sp\|P0AEJ0\|EMRB_ECOLI |
| 18732_chromosome | emrD | *Phytobacter diazotrophicus* | Pd-PT1 | | AGMOIM_01999 | BAC0149\|emrD\|sp\|P31442\|EMRD_ECOLI | 82.308 | 390 | 69 | 0 | 1 | 390 | 1 | 390 | 0 | 566 | 94 | BAC0149\|emrD\|sp\|P31442\|EMRD_ECOLI |
| 18732_chromosome | emrR | *Phytobacter diazotrophicus* | Pd-PT1 | | AGMOIM_04536 | BAC0559\|emrR\|sp\|P0ACR9\|MPRA_ECOLI | 91.429 | 175 | 15 | 0 | 1 | 175 | 1 | 175 | 1,52E-105 | 335 | 99 | BAC0559\|emrR\|sp\|P0ACR9\|MPRA_ECOLI |
| 18732_chromosome | fabI | *Phytobacter diazotrophicus* | Pd-PT1 | | AGMOIM_01706 | BAC0156\|fabI\|sp\|P0AEK4\|FABI_ECOLI | 93.893 | 262 | 16 | 0 | 1 | 262 | 1 | 262 | 0 | 510 | 100 | BAC0156\|fabI\|sp\|P0AEK4\|FABI_ECOLI |
| 18732_chromosome | fieF/yiip | *Phytobacter diazotrophicus* | Pd-PT1 | | AGMOIM_04146 | BAC0167\|fieF/yiip\|sp\|P69380\|FIEF_ECOLI | 88.356 | 292 | 34 | 0 | 1 | 292 | 1 | 292 | 0 | 516 | 99 | BAC0167\|fieF/yiip\|sp\|P69380\|FIEF_ECOLI |
| 18732_chromosome | glpF | *Phytobacter diazotrophicus* | Pd-PT1 | | AGMOIM_04159 | BAC0181\|glpF\|sp\|P0AER0\|GLPF_ECOLI | 89.362 | 282 | 29 | 1 | 1 | 282 | 1 | 281 | 0 | 515 | 100 | BAC0181\|glpF\|sp\|P0AER0\|GLPF_ECOLI |
| 18732_chromosome | ibpA | *Phytobacter diazotrophicus* | Pd-PT1 | | AGMOIM_02009 | BAC0194\|ibpA\|sp\|P0C054\|IBPA_ECOLI | 94.161 | 137 | 8 | 0 | 1 | 137 | 1 | 137 | 9,34E-80 | 265 | 100 | BAC0194\|ibpA\|sp\|P0C054\|IBPA_ECOLI |
| 18732_chromosome | ibpB | *Phytobacter diazotrophicus* | Pd-PT1 | | AGMOIM_02008 | BAC0195\|ibpB\|sp\|P0C058\|IBPB_ECOLI | 80.986 | 142 | 27 | 0 | 1 | 142 | 1 | 142 | 2,54E-70 | 244 | 100 | BAC0195\|ibpB\|sp\|P0C058\|IBPB_ECOLI |
| 18732_chromosome | iclR | *Phytobacter diazotrophicus* | Pd-PT1 | | AGMOIM_05161 | BAC0196\|iclR\|sp\|P16528\|ICLR_ECOLI | 87.591 | 274 | 34 | 0 | 1 | 274 | 1 | 274 | 0 | 497 | 99 | BAC0196\|iclR\|sp\|P16528\|ICLR_ECOLI |
| 18732_chromosome | kexD | *Phytobacter diazotrophicus* | Pd-PT1 | | AGMOIM_03099 | BAC0492\|kexD\|tr\|A6TA71\|A6TA71_KLEP7 | 85.921 | 1037 | 146 | 0 | 1 | 1037 | 1 | 1037 | 0 | 1835 | 99 | BAC0492\|kexD\|tr\|A6TA71\|A6TA71_KLEP7 |
| 18732_chromosome | kpnE | *Phytobacter diazotrophicus* | Pd-PT1 | | AGMOIM_02947 | BAC0476\|kpnE\|tr\|C4X7Z3\|C4X7Z3_KLEPN | 81.667 | 120 | 22 | 0 | 1 | 120 | 1 | 120 | 1.63e-65 | 189 | 100 | BAC0476\|kpnE\|tr\|C4X7Z3\|C4X7Z3_KLEPN |
| 18732_chromosome | kpnF | *Phytobacter diazotrophicus* | Pd-PT1 | | AGMOIM_02948 | BAC0477\|kpnF\|tr\|C4X7Z4\|C4X7Z4_KLEPN | 83.486 | 109 | 18 | 0 | 1 | 109 | 1 | 109 | 6.4e-63 | 182 | 100 | BAC0477\|kpnF\|tr\|C4X7Z4\|C4X7Z4_KLEPN |
| 18732_chromosome | kpnO | *Phytobacter diazotrophicus* | Pd-PT1 | | AGMOIM_02580 | BAC0529\|kpnO\|tr\|C4XBC3\|C4XBC3_KLEPN | 82.4 | 375 | 54 | 3 | 1 | 373 | 1 | 365 | 0 | 606 | 100 | BAC0529\|kpnO\|tr\|C4XBC3\|C4XBC3_KLEPN |
| 18732_chromosome | marA | *Phytobacter diazotrophicus* | Pd-PT1 | | AGMOIM_01583 | BAC0560\|marA\|sp\|P0ACH5\|MARA_ECOLI | 92.126 | 127 | 10 | 0 | 1 | 127 | 1 | 127 | 2,63E-71 | 245 | 100 | BAC0560\|marA\|sp\|P0ACH5\|MARA_ECOLI |
| 18732_chromosome | marR | *Phytobacter diazotrophicus* | Pd-PT1 | | AGMOIM_01584 | BAC0561\|marR\|sp\|P27245\|MARR_ECOLI | 86.806 | 144 | 19 | 0 | 11 | 154 | 1 | 144 | 8.17e-94 | 263 | 94 | BAC0561\|marR\|sp\|P27245\|MARR_ECOLI |
| 18732_chromosome | mdfA/cmr | *Phytobacter diazotrophicus* | Pd-PT1 | | AGMOIM_01024 | BAC0208\|mdfA/cmr\|sp\|P0AEY8\|MDFA_ECO | 87.286 | 409 | 52 | 0 | 1 | 409 | 1 | 409 | 0 | 716 | 99 | BAC0208\|mdfA/cmr\|sp\|P0AEY8\|MDFA_ECOL |
| 18732_chromosome | mdtB/yegN | *Phytobacter diazotrophicus* | Pd-PT1 | | AGMOIM_03692 | BAC0211\|mdtB/yegN\|sp\|P76398\|MDTB_EC | 90.192 | 1040 | 102 | 0 | 1 | 1040 | 1 | 1040 | 0 | 1837 | 100 | BAC0211\|mdtB/yegN\|sp\|P76398\|MDTB_ECO |
| 18732_chromosome | mdtC/yegO | *Phytobacter diazotrophicus* | Pd-PT1 | | AGMOIM_03693 | BAC0212\|mdtC/yegO\|sp\|P76399\|MDTC_EC | 89.561 | 1025 | 107 | 0 | 1 | 1025 | 1 | 1025 | 0 | 1819 | 100 | BAC0212\|mdtC/yegO\|sp\|P76399\|MDTC_ECO |
| 18732_chromosome | mdtG/yceE | *Phytobacter diazotrophicus* | Pd-PT1 | | AGMOIM_04313 | BAC0215\|mdtG/yceE\|sp\|P25744\|MDTG_EC | 83.168 | 404 | 68 | 0 | 2 | 405 | 5 | 408 | 0 | 660 | 99 | BAC0215\|mdtG/yceE\|sp\|P25744\|MDTG_ECO |
| 18732_chromosome | mdtK/ydhE | *Phytobacter diazotrophicus* | Pd-PT1 | | AGMOIM_03201 | BAC0218\|mdtK/ydhE\|sp\|P37340\|MDTK_EC | 89.278 | 457 | 49 | 0 | 1 | 457 | 1 | 457 | 0 | 814 | 100 | BAC0218\|mdtK/ydhE\|sp\|P37340\|MDTK_ECO |
| 18732_chromosome | mgtA | *Phytobacter diazotrophicus* | Pd-PT1 | | AGMOIM_02295 | BAC0087\|mgtA\|sp\|P0ABB8\|ATMA_ECOLI | 85.128 | 901 | 131 | 1 | 1 | 901 | 1 | 898 | 0 | 1600 | 100 | BAC0087\|mgtA\|sp\|P0ABB8\|ATMA_ECOLI |
| 18732_chromosome | mntH/yfeP | *Phytobacter diazotrophicus* | Pd-PT1 | | AGMOIM_00958 | BAC0251\|mntH/yfeP\|sp\|P0A769\|MNTH_EC | 90.291 | 412 | 40 | 0 | 1 | 412 | 1 | 412 | 0 | 731 | 100 | BAC0251\|mntH/yfeP\|sp\|P0A769\|MNTH_ECO |
| 18732_chromosome | mntP/yebN | *Phytobacter diazotrophicus* | Pd-PT1 | | AGMOIM_02740 | BAC0252\|mntP/yebN\|sp\|P76264\|MNTP_EC | 82.796 | 186 | 32 | 0 | 1 | 186 | 1 | 186 | 2.72e-113 | 316 | 99 | BAC0252\|mntP/yebN\|sp\|P76264\|MNTP_ECO |
| 18732_chromosome | mntR | *Phytobacter diazotrophicus* | Pd-PT1 | | AGMOIM_01257 | BAC0253\|mntR\|sp\|P0A9F1\|MNTR_ECOLI | 89.542 | 153 | 15 | 1 | 1 | 152 | 1 | 153 | 6,73E-81 | 269 | 97 | BAC0253\|mntR\|sp\|P0A9F1\|MNTR_ECOLI |
| 18732_chromosome | modA | *Phytobacter diazotrophicus* | Pd-PT1 | | AGMOIM_01371 | BAC0609\|modA\|sp\|P37329\|MODA_ECOLI | 83.529 | 255 | 42 | 0 | 1 | 255 | 1 | 255 | 6.3e-160 | 439 | 99 | BAC0609\|modA\|sp\|P37329\|MODA_ECOLI |
| 18732_chromosome | modB | *Phytobacter diazotrophicus* | Pd-PT1 | | AGMOIM_01370 | BAC0610\|modB\|sp\|P0AF01\|MODB_ECOLI | 91.703 | 229 | 19 | 0 | 1 | 229 | 1 | 229 | 1.23e-140 | 388 | 100 | BAC0610\|modB\|sp\|P0AF01\|MODB_ECOLI |

| | | | | | | | | | | | | | | | | | |
|---|---|---|---|---|---|---|---|---|---|---|---|---|---|---|---|---|---|
| 18732_chromosome | modC | *Phytobacter diazotrophicus* | Pd-PT1 | AGMOIM_01369 | BAC0611\|modC\|sp\|P09833\|MODC_ECOLI | 85.795 | 352 | 50 | 0 | 1 | 352 | 1 | 352 | 0 | 583 | 100 | BAC0611\|modC\|sp\|P09833\|MODC_ECOLI |
| 18732_chromosome | modE | *Phytobacter diazotrophicus* | Pd-PT1 | AGMOIM_01374 | BAC0608\|modE\|sp\|P0A9G8\|MODE_ECOLI | 82.061 | 262 | 47 | 0 | 1 | 262 | 1 | 262 | 1.69e-141 | 393 | 100 | BAC0608\|modE\|sp\|P0A9G8\|MODE_ECOLI |
| 18732_chromosome | nfsA | *Phytobacter diazotrophicus* | Pd-PT1 | AGMOIM_01008 | BAC0540\|nfsA\|sp\|P17117\|NFSA_ECOLI | 81.667 | 240 | 44 | 0 | 1 | 240 | 1 | 240 | 3,13E-128 | 398 | 100 | BAC0540\|nfsA\|sp\|P17117\|NFSA_ECOLI |
| 18732_chromosome | nikA | *Phytobacter diazotrophicus* | Pd-PT1 | AGMOIM_00556 | BAC0270\|nikA\|sp\|P33590\|NIKA_ECOLI | 80.88 | 523 | 100 | 0 | 1 | 523 | 2 | 524 | 0 | 899 | 100 | BAC0270\|nikA\|sp\|P33590\|NIKA_ECOLI |
| 18732_chromosome | nikB | *Phytobacter diazotrophicus* | Pd-PT1 | AGMOIM_00557 | BAC0271\|nikB\|sp\|P33591\|NIKB_ECOLI | 84.076 | 314 | 50 | 0 | 1 | 314 | 1 | 314 | 0 | 548 | 100 | BAC0271\|nikB\|sp\|P33591\|NIKB_ECOLI |
| 18732_chromosome | nikC | *Phytobacter diazotrophicus* | Pd-PT1 | AGMOIM_00558 | BAC0272\|nikC\|sp\|P0AFA9\|NIKC_ECOLI | 84.477 | 277 | 43 | 0 | 1 | 277 | 1 | 277 | 5.59e-163 | 449 | 100 | BAC0272\|nikC\|sp\|P0AFA9\|NIKC_ECOLI |
| 18732_chromosome | nikR | *Phytobacter diazotrophicus* | Pd-PT1 | AGMOIM_00561 | BAC0275\|nikR\|sp\|P0A6Z6\|NIKR_ECOLI | 81.818 | 132 | 24 | 0 | 1 | 132 | 1 | 132 | 2.55e-68 | 198 | 89 | BAC0275\|nikR\|sp\|P0A6Z6\|NIKR_ECOLI |
| 18732_chromosome | oqxA | *Phytobacter diazotrophicus* | Pd-PT1 | AGMOIM_04694 | BAC0294\|oqxA\|tr\|Q69HW3\|Q69HW3_ECOL | 90.537 | 391 | 37 | 0 | 1 | 391 | 1 | 391 | 0 | 684 | 100 | BAC0294\|oqxA\|tr\|Q69HW3\|Q69HW3_ECOLX |
| 18732_chromosome | oqxB | *Phytobacter diazotrophicus* | Pd-PT1 | AGMOIM_04695 | BAC0295\|oqxB\|tr\|Q69HW2\|Q69HW2_ECOL | 96.952 | 1050 | 32 | 0 | 1 | 1050 | 1 | 1050 | 0 | 2056 | 100 | BAC0295\|oqxB\|tr\|Q69HW2\|Q69HW2_ECOLX |
| 18732_chromosome | ostA/lptD | *Phytobacter diazotrophicus* | Pd-PT1 | AGMOIM_05295 | BAC0296\|ostA/lptD\|sp\|P31554\|LPTD_ECOLI | 82.398 | 784 | 134 | 3 | 9 | 788 | 1 | 784 | 0 | 1366 | 99 | BAC0296\|ostA/lptD\|sp\|P31554\|LPTD_ECOLI |
| 18732_chromosome | oxyRkp | *Phytobacter diazotrophicus* | Pd-PT1 | AGMOIM_04195 | BAC0536\|oxyRkp\|tr\|C4WZN6\|C4WZN6_KLE | 97.705 | 305 | 7 | 0 | 1 | 305 | 1 | 305 | 0 | 611 | 100 | BAC0536\|oxyRkp\|tr\|C4WZN6\|C4WZN6_KLEP |
| 18732_chromosome | pcoA | *Phytobacter diazotrophicus* | Pd-PT1 | AGMOIM_02099 | BAC0303\|pcoA\|sp\|Q47452\|PCOA_ECOLX | 100 | 605 | 0 | 0 | 1 | 605 | 1 | 605 | 0 | 1255 | 100 | BAC0303\|pcoA\|sp\|Q47452\|PCOA_ECOLX |
| 18732_chromosome | pcoB | *Phytobacter diazotrophicus* | Pd-PT1 | AGMOIM_02098 | BAC0304\|pcoB\|sp\|Q47453\|PCOB_ECOLX | 100 | 296 | 0 | 0 | 3 | 298 | 1 | 296 | 0 | 609 | 99 | BAC0304\|pcoB\|sp\|Q47453\|PCOB_ECOLX |
| 18732_chromosome | pcoC | *Phytobacter diazotrophicus* | Pd-PT1 | AGMOIM_02097 | BAC0305\|pcoC\|sp\|Q47454\|PCOC_ECOLX | 100 | 126 | 0 | 0 | 1 | 126 | 1 | 126 | 1,04E-75 | 256 | 100 | BAC0305\|pcoC\|sp\|Q47454\|PCOC_ECOLX |
| 18732_chromosome | pcoD | *Phytobacter diazotrophicus* | Pd-PT1 | AGMOIM_02096 | BAC0306\|pcoD\|sp\|Q47455\|PCOD_ECOLX | 99.676 | 309 | 1 | 0 | 1 | 309 | 1 | 309 | 0 | 611 | 100 | BAC0306\|pcoD\|sp\|Q47455\|PCOD_ECOLX |
| 18732_chromosome | pcoE | *Phytobacter diazotrophicus* | Pd-PT1 | AGMOIM_02093 | BAC0307\|pcoE\|sp\|Q47459\|PCOE_ECOLX | 90.972 | 144 | 13 | 0 | 1 | 144 | 1 | 144 | 1.94e-83 | 237 | 100 | BAC0307\|pcoE\|sp\|Q47459\|PCOE_ECOLX |
| 18732_chromosome | pcoR | *Phytobacter diazotrophicus* | Pd-PT1 | AGMOIM_02095 | BAC0308\|pcoR\|sp\|Q47456\|PCOR_ECOLX | 99.558 | 226 | 1 | 0 | 1 | 226 | 1 | 226 | 4.31e-167 | 455 | 100 | BAC0308\|pcoR\|sp\|Q47456\|PCOR_ECOLX |
| 18732_chromosome | pcoS | *Phytobacter diazotrophicus* | Pd-PT1 | AGMOIM_02094 | BAC0309\|pcoS\|sp\|Q47457\|PCOS_ECOLX | 98.712 | 466 | 6 | 0 | 1 | 466 | 1 | 466 | 0 | 945 | 100 | BAC0309\|pcoS\|sp\|Q47457\|PCOS_ECOLX |
| 18732_chromosome | phoB | *Phytobacter diazotrophicus* | Pd-PT1 | AGMOIM_04394 | BAC0530\|phoB\|tr\|C4X6T6\|C4X6T6_KLEPN | 90.991 | 222 | 20 | 0 | 1 | 222 | 15 | 236 | 3,26E-136 | 417 | 99 | BAC0530\|phoB\|tr\|C4X6T6\|C4X6T6_KLEPN |
| 18732_chromosome | phoR | *Phytobacter diazotrophicus* | Pd-PT1 | AGMOIM_04393 | BAC0531\|phoR\|tr\|C4X6T5\|C4X6T5_KLEPN | 81.59 | 478 | 87 | 1 | 1 | 477 | 5 | 482 | 0 | 827 | 99 | BAC0531\|phoR\|tr\|C4X6T5\|C4X6T5_KLEPN |
| 18732_chromosome | pitA | *Phytobacter diazotrophicus* | Pd-PT1 | AGMOIM_01055 | BAC0312\|pitA\|sp\|P0AFJ7\|PITA_ECOLI | 85.972 | 499 | 69 | 1 | 1 | 498 | 1 | 499 | 0 | 844 | 100 | BAC0312\|pitA\|sp\|P0AFJ7\|PITA_ECOLI |
| 18732_chromosome | pstA | *Phytobacter diazotrophicus* | Pd-PT1 | AGMOIM_02039 | BAC0315\|pstA\|sp\|P07654\|PSTA_ECOLI | 91.525 | 295 | 25 | 0 | 1 | 295 | 1 | 295 | 0 | 544 | 100 | BAC0315\|pstA\|sp\|P07654\|PSTA_ECOLI |
| 18732_chromosome | pstB | *Phytobacter diazotrophicus* | Pd-PT1 | AGMOIM_02038 | BAC0316\|pstB\|sp\|P0AAH0\|PSTB_ECOLI | 97.276 | 257 | 7 | 0 | 1 | 257 | 1 | 257 | 0 | 526 | 100 | BAC0316\|pstB\|sp\|P0AAH0\|PSTB_ECOLI |
| 18732_chromosome | pstC | *Phytobacter diazotrophicus* | Pd-PT1 | AGMOIM_02040 | BAC0317\|pstC\|sp\|P0AGH8\|PSTC_ECOLI | 94.984 | 319 | 16 | 0 | 1 | 319 | 1 | 319 | 0 | 594 | 100 | BAC0317\|pstC\|sp\|P0AGH8\|PSTC_ECOLI |
| 18732_chromosome | pstS | *Phytobacter diazotrophicus* | Pd-PT1 | AGMOIM_02041 | BAC0318\|pstS\|sp\|P0AG82\|PSTS_ECOLI | 87.861 | 346 | 42 | 0 | 1 | 346 | 1 | 346 | 0 | 602 | 100 | BAC0318\|pstS\|sp\|P0AG82\|PSTS_ECOLI |
| 18732_chromosome | rcnR/yohL | *Phytobacter diazotrophicus* | Pd-PT1 | AGMOIM_01869 | BAC0332\|rcnR/yohL\|sp\|P64530\|RCNR_ECO | 87.778 | 90 | 11 | 0 | 1 | 90 | 1 | 90 | 2,23E-39 | 161 | 100 | BAC0332\|rcnR/yohL\|sp\|P64530\|RCNR_ECOL |
| 18732_chromosome | robA | *Phytobacter diazotrophicus* | Pd-PT1 | AGMOIM_05227 | BAC0334\|robA\|sp\|P0ACI0\|ROB_ECOLI | 81.315 | 289 | 54 | 0 | 1 | 289 | 1 | 289 | 2,26E-164 | 494 | 100 | BAC0334\|robA\|sp\|P0ACI0\|ROB_ECOLI |
| 18732_chromosome | rpoS | *Phytobacter diazotrophicus* | Pd-PT1 | AGMOIM_03438 | BAC0335\|rpoS\|sp\|P35540\|RPOS_SHIFL | 98.788 | 330 | 4 | 0 | 1 | 330 | 1 | 330 | 0 | 652 | 100 | BAC0335\|rpoS\|sp\|P35540\|RPOS_SHIFL |
| 18732_chromosome | silA | *Phytobacter diazotrophicus* | Pd-PT1 | AGMOIM_02106 | BAC0341\|silA\|sp\|Q9ZHC9\|SILA_SALTM | 99.332 | 1048 | 7 | 0 | 1 | 1048 | 1 | 1048 | 0 | 2106 | 100 | BAC0341\|silA\|sp\|Q9ZHC9\|SILA_SALTM |
| 18732_chromosome | silB | *Phytobacter diazotrophicus* | Pd-PT1 | AGMOIM_02107 | BAC0342\|silB\|sp\|Q9ZHD0\|SILB_SALTM | 96.279 | 430 | 16 | 0 | 1 | 430 | 1 | 430 | 0 | 858 | 100 | BAC0342\|silB\|sp\|Q9ZHD0\|SILB_SALTM |
| 18732_chromosome | silC | *Phytobacter diazotrophicus* | Pd-PT1 | AGMOIM_02109 | BAC0343\|silC\|sp\|Q9ZHD2\|SILC_SALTM | 96.746 | 461 | 15 | 0 | 1 | 461 | 1 | 461 | 0 | 908 | 100 | BAC0343\|silC\|sp\|Q9ZHD2\|SILC_SALTM |
| 18732_chromosome | silE | *Phytobacter diazotrophicus* | Pd-PT1 | AGMOIM_02112 | BAC0344\|silE\|sp\|Q9Z4N3\|SILE_SALTM | 80.42 | 143 | 28 | 0 | 1 | 143 | 1 | 143 | 1.19e-84 | 239 | 100 | BAC0344\|silE\|sp\|Q9Z4N3\|SILE_SALTM |
| 18732_chromosome | silF | *Phytobacter diazotrophicus* | Pd-PT1 | AGMOIM_02108 | tr\|R4WBT7\|R4WBT7_KLEPN | 97.436 | 117 | 3 | 0 | 1 | 117 | 1 | 117 | 1.37e-82 | 232 | 100 | tr\|R4WBT7\|R4WBT7_KLEPN |
| 18732_chromosome | silP | *Phytobacter diazotrophicus* | Pd-PT1 | AGMOIM_02104 | BAC0346\|silP\|sp\|Q9ZHC7\|SILP_SALTM | 98.157 | 814 | 14 | 1 | 1 | 813 | 11 | 824 | 0 | 1625 | 100 | BAC0346\|silP\|sp\|Q9ZHC7\|SILP_SALTM |
| 18732_chromosome | silR | *Phytobacter diazotrophicus* | Pd-PT1 | AGMOIM_02110 | BAC0347\|silR\|sp\|Q9ZHD3\|SILR_SALTM | 92.982 | 228 | 14 | 2 | 1 | 226 | 1 | 228 | 1,07E-136 | 419 | 100 | BAC0347\|silR\|sp\|Q9ZHD3\|SILR_SALTM |
| 18732_chromosome | silS | *Phytobacter diazotrophicus* | Pd-PT1 | AGMOIM_02111 | BAC0348\|silS\|sp\|Q9ZHD4\|SILS_SALTM | 92.713 | 494 | 32 | 3 | 1 | 490 | 1 | 494 | 0 | 922 | 99 | BAC0348\|silS\|sp\|Q9ZHD4\|SILS_SALTM |
| 18732_chromosome | smdA | *Phytobacter diazotrophicus* | Pd-PT1 | AGMOIM_03359 | BAC0353\|smdA\|tr\|A7VN01\|A7VN01_SERMA | 81.261 | 587 | 110 | 0 | 1 | 587 | 1 | 587 | 0 | 951 | 100 | BAC0353\|smdA\|tr\|A7VN01\|A7VN01_SERMA |
| 18732_chromosome | sodA | *Phytobacter diazotrophicus* | Pd-PT1 | AGMOIM_04139 | BAC0368\|sodA\|sp\|P00448\|SODM_ECOLI | 97.087 | 206 | 6 | 0 | 1 | 206 | 1 | 206 | 1,32E-136 | 417 | 100 | BAC0368\|sodA\|sp\|P00448\|SODM_ECOLI |
| 18732_chromosome | sodB | *Phytobacter diazotrophicus* | Pd-PT1 | AGMOIM_03190 | BAC0707\|sodB\|sp\|P0AGD3\|SODF_ECOLI | 90.674 | 193 | 18 | 0 | 1 | 193 | 1 | 193 | 2,05E-117 | 367 | 100 | BAC0707\|sodB\|sp\|P0AGD3\|SODF_ECOLI |
| 18732_chromosome | soxR | *Phytobacter diazotrophicus* | Pd-PT1 | AGMOIM_05099 | BAC0370\|soxR\|sp\|P0ACS2\|SOXR_ECOLI | 88.816 | 152 | 17 | 0 | 1 | 152 | 1 | 152 | 7,89E-86 | 281 | 100 | BAC0370\|soxR\|sp\|P0ACS2\|SOXR_ECOLI |
| 18732_chromosome | soxS | *Phytobacter diazotrophicus* | Pd-PT1 | AGMOIM_05100 | BAC0371\|soxS\|sp\|P0A9E2\|SOXS_ECOLI | 90.476 | 105 | 10 | 0 | 1 | 105 | 1 | 105 | 3.8e-69 | 197 | 98 | BAC0371\|soxS\|sp\|P0A9E2\|SOXS_ECOLI |
| 18732_chromosome | sugE | *Phytobacter diazotrophicus* | Pd-PT1 | AGMOIM_00690 | BAC0378\|sugE\|sp\|P69937\|SUGE_ECOLI | 87.5 | 104 | 13 | 0 | 1 | 104 | 1 | 104 | 3.32e-59 | 172 | 99 | BAC0378\|sugE\|sp\|P69937\|SUGE_ECOLI |
| 18732_chromosome | tolC | *Phytobacter diazotrophicus* | Pd-PT1 | AGMOIM_03823 | BAC0393\|tolC\|sp\|P02930\|TOLC_ECOLI | 86.57 | 484 | 61 | 2 | 1 | 480 | 1 | 484 | 0 | 825 | 99 | BAC0393\|tolC\|sp\|P02930\|TOLC_ECOLI |
| 18732_chromosome | ychH | *Phytobacter diazotrophicus* | Pd-PT1 | AGMOIM_04874 | BAC0434\|ychH\|sp\|P0AB49\|YCHH_ECOLI | 88.043 | 92 | 10 | 1 | 1 | 91 | 1 | 92 | 9,57E-32 | 140 | 100 | BAC0434\|ychH\|sp\|P0AB49\|YCHH_ECOLI |
| 18732_chromosome | yieF | *Phytobacter diazotrophicus* | Pd-PT1 | AGMOIM_02031 | BAC0541\|yieF\|sp\|P0AGE6\|YIEF_ECOLI | 86.631 | 187 | 25 | 0 | 1 | 187 | 1 | 187 | 2.32e-122 | 338 | 99 | BAC0541\|yieF\|sp\|P0AGE6\|YIEF_ECOLI |
| 18732_chromosome | zntR/yhdM | *Phytobacter diazotrophicus* | Pd-PT1 | AGMOIM_00230 | BAC0462\|zntR/yhdM\|sp\|P0ACS5\|ZNTR_EC | 86.861 | 137 | 18 | 0 | 1 | 137 | 1 | 137 | 9.85e-90 | 252 | 99 | BAC0462\|zntR/yhdM\|sp\|P0ACS5\|ZNTR_ECO |
| 18732_chromosome | znuB/yebI | *Phytobacter diazotrophicus* | Pd-PT1 | AGMOIM_02785 | BAC0464\|znuB/yebI\|sp\|P39832\|ZNUB_ECO | 93.103 | 261 | 18 | 0 | 1 | 261 | 1 | 261 | 2,35E-158 | 476 | 100 | BAC0464\|znuB/yebI\|sp\|P39832\|ZNUB_ECOL |
| 18732_chromosome | znuC/yebM | *Phytobacter diazotrophicus* | Pd-PT1 | AGMOIM_02784 | BAC0465\|znuC/yebM\|sp\|P0A9X1\|ZNUC_EC | 88 | 250 | 30 | 0 | 1 | 250 | 1 | 250 | 2,53E-148 | 450 | 99 | BAC0465\|znuC/yebM\|sp\|P0A9X1\|ZNUC_ECO |
| 18732_chromosome | zraR/hydH | *Phytobacter diazotrophicus* | Pd-PT1 | AGMOIM_01224 | BAC0467\|zraR/hydH\|sp\|P14375\|ZRAR_ECO | 83.296 | 443 | 72 | 1 | 1 | 443 | 1 | 441 | 0 | 745 | 100 | BAC0467\|zraR/hydH\|sp\|P14375\|ZRAR_ECOL |
| 18732_chromosome | zupT/ygiE | *Phytobacter diazotrophicus* | Pd-PT1 | AGMOIM_03827 | BAC0469\|zupT/ygiE\|sp\|P0A8H3\|ZUPT_ECO | 88.803 | 259 | 27 | 1 | 1 | 259 | 1 | 257 | 9,00E-142 | 431 | 100 | BAC0469\|zupT/ygiE\|sp\|P0A8H3\|ZUPT_ECOL |
| 18732_chromosome | zur/yjbK | *Phytobacter diazotrophicus* | Pd-PT1 | AGMOIM_05120 | BAC0470\|zur/yjbK\|sp\|P0AC51\|ZUR_ECOLI | 88.304 | 171 | 20 | 0 | 1 | 171 | 1 | 171 | 2.17e-114 | 317 | 100 | BAC0470\|zur/yjbK\|sp\|P0AC51\|ZUR_ECOLI |
| 18754_chromosome | acrA | *Phytobacter diazotrophicus* | Pd-PT2 | JFDBPF_02038 | BAC0005\|acrA\|sp\|P0AE06\|ACRA_ECOLI | 84.171 | 398 | 62 | 1 | 1 | 398 | 1 | 397 | 0 | 642 | 100 | BAC0005\|acrA\|sp\|P0AE06\|ACRA_ECOLI |
| 18754_chromosome | acrB | *Phytobacter diazotrophicus* | Pd-PT2 | JFDBPF_02039 | BAC0006\|acrB\|sp\|P31224\|ACRB_ECOLI | 89.323 | 1049 | 112 | 0 | 1 | 1049 | 1 | 1049 | 0 | 1909 | 100 | BAC0006\|acrB\|sp\|P31224\|ACRB_ECOLI |
| 18754_chromosome | acrD | *Phytobacter diazotrophicus* | Pd-PT2 | JFDBPF_03266 | BAC0563\|acrD\|tr\|Q8ZN77\|Q8ZN77_SALTY | 90.821 | 1035 | 95 | 0 | 1 | 1035 | 1 | 1035 | 0 | 1950 | 99 | BAC0563\|acrD\|tr\|Q8ZN77\|Q8ZN77_SALTY |
| 18754_chromosome | actP/yjcG | *Phytobacter diazotrophicus* | Pd-PT2 | JFDBPF_05038 | BAC0564\|actP/yjcG\|sp\|P32705\|ACTP_ECOL | 90.893 | 549 | 50 | 0 | 1 | 549 | 1 | 549 | 0 | 1010 | 100 | BAC0564\|actP/yjcG\|sp\|P32705\|ACTP_ECOLI |
| 18754_chromosome | arsB | *Phytobacter diazotrophicus* | Pd-PT2 | JFDBPF_05632 | BAC0577\|arsB\|sp\|P74985\|ARSB_YEREN | 90.676 | 429 | 40 | 0 | 1 | 429 | 1 | 429 | 0 | 767 | 100 | BAC0577\|arsB\|sp\|P74985\|ARSB_YEREN |
| 18754_chromosome | arsC | *Phytobacter diazotrophicus* | Pd-PT2 | JFDBPF_00413 | BAC0584\|arsC\|sp\|O50595\|ARSC_ACIMA | 92.199 | 141 | 11 | 0 | 1 | 141 | 1 | 141 | 1,37E-79 | 267 | 100 | BAC0584\|arsC\|sp\|O50595\|ARSC_ACIMA |
| 18754_chromosome | arsC | *Phytobacter diazotrophicus* | Pd-PT2 | JFDBPF_05633 | BAC0584\|arsC\|sp\|O50595\|ARSC_ACIMA | 83.688 | 141 | 23 | 0 | 1 | 141 | 1 | 141 | 8.91e-92 | 258 | 100 | BAC0584\|arsC\|sp\|O50595\|ARSC_ACIMA |
| 18754_chromosome | arsH | *Phytobacter diazotrophicus* | Pd-PT2 | JFDBPF_05630 | BAC0034\|arsH\|tr\|E8PS81\|E8PS81_YERPE | 91.81 | 232 | 19 | 0 | 1 | 232 | 1 | 232 | 2.06e-164 | 449 | 100 | BAC0034\|arsH\|tr\|E8PS81\|E8PS81_YERPE |
| 18754_chromosome | arsR | *Phytobacter diazotrophicus* | Pd-PT2 | JFDBPF_05631 | BAC0588\|arsR\|tr\|P74986\|P74986_YEREN | 82.178 | 101 | 17 | 1 | 1 | 100 | 1 | 101 | 6.64e-59 | 172 | 94 | BAC0588\|arsR\|tr\|P74986\|P74986_YEREN |
| 18754_chromosome | baeR | *Phytobacter diazotrophicus* | Pd-PT2 | JFDBPF_04728 | BAC0039\|baeR\|sp\|P69228\|BAER_ECOLI | 93.333 | 240 | 16 | 0 | 1 | 240 | 1 | 240 | 2,21E-152 | 459 | 100 | BAC0039\|baeR\|sp\|P69228\|BAER_ECOLI |
| 18754_chromosome | bcr | *Phytobacter diazotrophicus* | Pd-PT2 | JFDBPF_01576 | BAC0041\|bcr\|sp\|P28246\|BCR_ECOLI | 85.859 | 396 | 56 | 0 | 1 | 396 | 1 | 396 | 0 | 661 | 99 | BAC0041\|bcr\|sp\|P28246\|BCR_ECOLI |
| 18754_chromosome | bhsA/ycfR/com | *Phytobacter diazotrophicus* | Pd-PT2 | JFDBPF_02221 | BAC0049\|bhsA/ycfR/comC\|sp\|P0AB40\|BHSA | 80 | 85 | 17 | 0 | 1 | 85 | 1 | 85 | 3,83E-31 | 140 | 100 | BAC0049\|bhsA/ycfR/comC\|sp\|P0AB40\|BHSA_ |
| 18754_chromosome | chrA | *Phytobacter diazotrophicus* | Pd-PT2 | JFDBPF_02436 | tr\|A0ABN6LZT4\|A0ABN6LZT4_9ENTR | 100 | 459 | 0 | 0 | 1 | 459 | 1 | 459 | 0 | 901 | 100 | tr\|A0ABN6LZT4\|A0ABN6LZT4_9ENTR |
| 18754_chromosome | chrB | *Phytobacter diazotrophicus* | Pd-PT2 | JFDBPF_02437 | tr\|A0ABN6LZX9\|A0ABN6LZX9_9ENTR | 100 | 325 | 0 | 0 | 1 | 325 | 1 | 325 | 0 | 665 | 100 | tr\|A0ABN6LZX9\|A0ABN6LZX9_9ENTR |
| 18754_chromosome | copA | *Phytobacter diazotrophicus* | Pd-PT2 | JFDBPF_02017 | BAC0725\|copA\|sp\|Q59385\|COPA_ECOLI | 84.772 | 834 | 126 | 1 | 1 | 833 | 1 | 834 | 0 | 1390 | 100 | BAC0725\|copA\|sp\|Q59385\|COPA_ECOLI |
| 18754_chromosome | corA | *Phytobacter diazotrophicus* | Pd-PT2 | JFDBPF_01951 | BAC0641\|corA\|sp\|P0A2R8\|CORA_SALTY | 95.253 | 316 | 15 | 0 | 1 | 316 | 1 | 316 | 0 | 616 | 100 | BAC0641\|corA\|sp\|P0A2R8\|CORA_SALTY |
| 18754_chromosome | corC | *Phytobacter diazotrophicus* | Pd-PT2 | JFDBPF_04455 | BAC0088\|corC\|sp\|P0A2L3\|CORC_SALTY | 93.493 | 292 | 18 | 1 | 1 | 291 | 1 | 292 | 0 | 526 | 100 | BAC0088\|corC\|sp\|P0A2L3\|CORC_SALTY |
| 18754_chromosome | corD | *Phytobacter diazotrophicus* | Pd-PT2 | JFDBPF_05348 | BAC0644\|corD\|sp\|Q56017\|APAG_SALTY | 85.6 | 125 | 18 | 0 | 1 | 125 | 1 | 125 | 1,25E-61 | 221 | 100 | BAC0644\|corD\|sp\|Q56017\|APAG_SALTY |
| 18754_chromosome | cpxA | *Phytobacter diazotrophicus* | Pd-PT2 | JFDBPF_03406 | BAC0532\|cpxA\|tr\|C4WZK5\|C4WZK5_KLEPN | 94.53 | 457 | 25 | 0 | 1 | 457 | 1 | 457 | 0 | 822 | 100 | BAC0532\|cpxA\|tr\|C4WZK5\|C4WZK5_KLEPN |
| 18754_chromosome | cpxR | *Phytobacter diazotrophicus* | Pd-PT2 | JFDBPF_03405 | BAC0533\|cpxR\|tr\|C4WZK6\|C4WZK6_KLEPN | 96.121 | 232 | 9 | 0 | 1 | 232 | 1 | 232 | 4.62e-155 | 425 | 100 | BAC0533\|cpxR\|tr\|C4WZK6\|C4WZK6_KLEPN |
| 18754_chromosome | cueR/ybbI | *Phytobacter diazotrophicus* | Pd-PT2 | JFDBPF_02016 | BAC0105\|cueR/ybbI\|sp\|P0A9G4\|CUER_EC | 84.328 | 134 | 21 | 0 | 1 | 134 | 1 | 134 | 2.51e-86 | 243 | 97 | BAC0105\|cueR/ybbI\|sp\|P0A9G4\|CUER_ECO |
| 18754_chromosome | cutA | *Phytobacter diazotrophicus* | Pd-PT2 | JFDBPF_03008 | BAC0113\|cutA\|sp\|P69488\|CUTA_ECOLI | 80.392 | 102 | 20 | 0 | 6 | 107 | 11 | 112 | 8.94e-61 | 177 | 95 | BAC0113\|cutA\|sp\|P69488\|CUTA_ECOLI |
| 18754_chromosome | cutE/lnt | *Phytobacter diazotrophicus* | Pd-PT2 | JFDBPF_04454 | BAC0115\|cutE/lnt\|sp\|P23930\|LNT_ECOLI | 83.203 | 512 | 86 | 0 | 1 | 512 | 1 | 512 | 0 | 880 | 100 | BAC0115\|cutE/lnt\|sp\|P23930\|LNT_ECOLI |
| 18754_chromosome | dsbA | *Phytobacter diazotrophicus* | Pd-PT2 | JFDBPF_01730 | BAC0136\|dsbA\|sp\|P0AEG4\|DSBA_ECOLI | 80.769 | 208 | 39 | 1 | 1 | 207 | 1 | 208 | 3,51E-114 | 360 | 100 | BAC0136\|dsbA\|sp\|P0AEG4\|DSBA_ECOLI |
| 18754_chromosome | dsbB | *Phytobacter diazotrophicus* | Pd-PT2 | JFDBPF_00658 | BAC0137\|dsbB\|sp\|P0A6M2\|DSBB_ECOLI | 82.955 | 176 | 30 | 0 | 1 | 176 | 1 | 176 | 1.18e-112 | 313 | 100 | BAC0137\|dsbB\|sp\|P0A6M2\|DSBB_ECOLI |
| 18754_chromosome | dsbC | *Phytobacter diazotrophicus* | Pd-PT2 | JFDBPF_02791 | BAC0138\|dsbC\|sp\|P0AEG6\|DSBC_ECOLI | 82.278 | 237 | 41 | 1 | 1 | 237 | 1 | 236 | 1.87e-149 | 411 | 100 | BAC0138\|dsbC\|sp\|P0AEG6\|DSBC_ECOLI |
| 18754_chromosome | emmdR | *Phytobacter diazotrophicus* | Pd-PT2 | JFDBPF_05685 | BAC0146\|emmdR\|tr\|D5CJ69\|D5CJ69_ENTC | 89.542 | 459 | 48 | 0 | 1 | 459 | 1 | 459 | 0 | 825 | 99 | BAC0146\|emmdR\|tr\|D5CJ69\|D5CJ69_ENTCC |
| 18754_chromosome | emrA | *Phytobacter diazotrophicus* | Pd-PT2 | JFDBPF_01478 | BAC0147\|emrA\|sp\|P27303\|EMRA_ECOLI | 83.077 | 390 | 66 | 0 | 1 | 390 | 1 | 390 | 0 | 659 | 100 | BAC0147\|emrA\|sp\|P27303\|EMRA_ECOLI |
| 18754_chromosome | emrB | *Phytobacter diazotrophicus* | Pd-PT2 | JFDBPF_01479 | BAC0148\|emrB\|sp\|P0AEJ0\|EMRB_ECOLI | 94.024 | 502 | 30 | 0 | 1 | 502 | 1 | 502 | 0 | 939 | 98 | BAC0148\|emrB\|sp\|P0AEJ0\|EMRB_ECOLI |
| 18754_chromosome | emrD | *Phytobacter diazotrophicus* | Pd-PT2 | JFDBPF_04171 | BAC0149\|emrD\|sp\|P31442\|EMRD_ECOLI | 82.564 | 390 | 68 | 0 | 1 | 390 | 1 | 390 | 0 | 567 | 94 | BAC0149\|emrD\|sp\|P31442\|EMRD_ECOLI |
| 18754_chromosome | emrR | *Phytobacter diazotrophicus* | Pd-PT2 | JFDBPF_01477 | BAC0559\|emrR\|sp\|P0ACR9\|MPRA_ECOLI | 91.429 | 175 | 15 | 0 | 1 | 175 | 1 | 175 | 1,52E-105 | 335 | 99 | BAC0559\|emrR\|sp\|P0ACR9\|MPRA_ECOLI |
| 18754_chromosome | fabI | *Phytobacter diazotrophicus* | Pd-PT2 | JFDBPF_00011 | BAC0156\|fabI\|sp\|P0AEK4\|FABI_ECOLI | 93.893 | 262 | 16 | 0 | 1 | 262 | 1 | 262 | 0 | 510 | 100 | BAC0156\|fabI\|sp\|P0AEK4\|FABI_ECOLI |
| 18754_chromosome | fieF/yiip | *Phytobacter diazotrophicus* | Pd-PT2 | JFDBPF_03403 | BAC0167\|fieF/yiip\|sp\|P69380\|FIEF_ECOLI | 88.356 | 292 | 34 | 0 | 1 | 292 | 1 | 292 | 0 | 516 | 99 | BAC0167\|fieF/yiip\|sp\|P69380\|FIEF_ECOLI |
| 18754_chromosome | glpF | *Phytobacter diazotrophicus* | Pd-PT2 | JFDBPF_03390 | BAC0181\|glpF\|sp\|P0AER0\|GLPF_ECOLI | 89.362 | 282 | 29 | 1 | 1 | 282 | 1 | 281 | 0 | 515 | 100 | BAC0181\|glpF\|sp\|P0AER0\|GLPF_ECOLI |
| 18754_chromosome | ibpA | *Phytobacter diazotrophicus* | Pd-PT2 | JFDBPF_04181 | BAC0194\|ibpA\|sp\|P0C054\|IBPA_ECOLI | 94.161 | 137 | 8 | 0 | 1 | 137 | 1 | 137 | 9,34E-80 | 265 | 100 | BAC0194\|ibpA\|sp\|P0C054\|IBPA_ECOLI |
| 18754_chromosome | ibpB | *Phytobacter diazotrophicus* | Pd-PT2 | JFDBPF_04180 | BAC0195\|ibpB\|sp\|P0C058\|IBPB_ECOLI | 80.986 | 142 | 27 | 0 | 1 | 142 | 1 | 142 | 2,54E-70 | 244 | 100 | BAC0195\|ibpB\|sp\|P0C058\|IBPB_ECOLI |
| 18754_chromosome | iclR | *Phytobacter diazotrophicus* | Pd-PT2 | JFDBPF_02752 | BAC0196\|iclR\|sp\|P16528\|ICLR_ECOLI | 87.591 | 274 | 34 | 0 | 1 | 274 | 1 | 274 | 0 | 497 | 99 | BAC0196\|iclR\|sp\|P16528\|ICLR_ECOLI |
| 18754_chromosome | kexD | *Phytobacter diazotrophicus* | Pd-PT2 | JFDBPF_03878 | BAC0492\|kexD\|tr\|A6TA71\|A6TA71_KLEP7 | 86.017 | 1037 | 145 | 0 | 1 | 1037 | 1 | 1037 | 0 | 1835 | 99 | BAC0492\|kexD\|tr\|A6TA71\|A6TA71_KLEP7 |
| 18754_chromosome | kpnE | *Phytobacter diazotrophicus* | Pd-PT2 | JFDBPF_00433 | BAC0476\|kpnE\|tr\|C4X7Z3\|C4X7Z3_KLEPN | 81.667 | 120 | 22 | 0 | 1 | 120 | 1 | 120 | 1.63e-65 | 189 | 100 | BAC0476\|kpnE\|tr\|C4X7Z3\|C4X7Z3_KLEPN |
| 18754_chromosome | kpnF | *Phytobacter diazotrophicus* | Pd-PT2 | JFDBPF_00434 | BAC0477\|kpnF\|tr\|C4X7Z4\|C4X7Z4_KLEPN | 83.486 | 109 | 18 | 0 | 1 | 109 | 1 | 109 | 6.4e-63 | 182 | 100 | BAC0477\|kpnF\|tr\|C4X7Z4\|C4X7Z4_KLEPN |

| | | | | | | | | | | | | | | | | | |
|---|---|---|---|---|---|---|---|---|---|---|---|---|---|---|---|---|---|
| 18754_chromosome | kpnO | *Phytobacter diazotrophicus* | Pd-PT2 | JFDBPF_01558 | BAC0529\|kpnO\|tr\|C4XBC3\|C4XBC3_KLEPN | 82.667 | 375 | 53 | 3 | 1 | 373 | 1 | 365 | 0 | 607 | 100 | BAC0529\|kpnO\|tr\|C4XBC3\|C4XBC3_KLEPN |
| 18754_chromosome | marA | *Phytobacter diazotrophicus* | Pd-PT2 | JFDBPF_00318 | BAC0560\|marA\|sp\|P0ACH5\|MARA_ECOLI | 92.126 | 127 | 10 | 0 | 1 | 127 | 1 | 127 | 2,63E-71 | 245 | 100 | BAC0560\|marA\|sp\|P0ACH5\|MARA_ECOLI |
| 18754_chromosome | marR | *Phytobacter diazotrophicus* | Pd-PT2 | JFDBPF_00319 | BAC0561\|marR\|sp\|P27245\|MARR_ECOLI | 87.5 | 144 | 18 | 0 | 11 | 154 | 1 | 144 | 5,68E-79 | 266 | 94 | BAC0561\|marR\|sp\|P27245\|MARR_ECOLI |
| 18754_chromosome | mdfA/cmr | *Phytobacter diazotrophicus* | Pd-PT2 | JFDBPF_01678 | BAC0208\|mdfA/cmr\|sp\|P0AEY8\|MDFA_ECO | 87.286 | 409 | 52 | 0 | 1 | 409 | 1 | 409 | 0 | 716 | 99 | BAC0208\|mdfA/cmr\|sp\|P0AEY8\|MDFA_ECOL |
| 18754_chromosome | mdtB/yegN | *Phytobacter diazotrophicus* | Pd-PT2 | JFDBPF_04724 | BAC0211\|mdtB/yegN\|sp\|P76398\|MDTB_ECO | 90.288 | 1040 | 101 | 0 | 1 | 1040 | 1 | 1040 | 0 | 1839 | 100 | BAC0211\|mdtB/yegN\|sp\|P76398\|MDTB_ECOL |
| 18754_chromosome | mdtC/yegO | *Phytobacter diazotrophicus* | Pd-PT2 | JFDBPF_04725 | BAC0212\|mdtC/yegO\|sp\|P76399\|MDTC_ECO | 89.756 | 1025 | 105 | 0 | 1 | 1025 | 1 | 1025 | 0 | 1823 | 100 | BAC0212\|mdtC/yegO\|sp\|P76399\|MDTC_ECO |
| 18754_chromosome | mdtG/yceE | *Phytobacter diazotrophicus* | Pd-PT2 | JFDBPF_02282 | BAC0215\|mdtG/yceE\|sp\|P25744\|MDTG_ECO | 83.168 | 404 | 68 | 0 | 2 | 405 | 5 | 408 | 0 | 660 | 99 | BAC0215\|mdtG/yceE\|sp\|P25744\|MDTG_ECO |
| 18754_chromosome | mdtK/ydhE | *Phytobacter diazotrophicus* | Pd-PT2 | JFDBPF_03978 | BAC0218\|mdtK/ydhE\|sp\|P37340\|MDTK_ECO | 89.059 | 457 | 50 | 0 | 1 | 457 | 1 | 457 | 0 | 813 | 100 | BAC0218\|mdtK/ydhE\|sp\|P37340\|MDTK_ECOL |
| 18754_chromosome | mgtA | *Phytobacter diazotrophicus* | Pd-PT2 | JFDBPF_04569 | BAC0087\|mgtA\|sp\|P0ABB8\|ATMA_ECOLI | 85.128 | 901 | 131 | 1 | 1 | 901 | 1 | 898 | 0 | 1600 | 100 | BAC0087\|mgtA\|sp\|P0ABB8\|ATMA_ECOLI |
| 18754_chromosome | mntH/yfeP | *Phytobacter diazotrophicus* | Pd-PT2 | JFDBPF_04282 | BAC0251\|mntH/yfeP\|sp\|P0A769\|MNTH_ECO | 90.291 | 412 | 40 | 0 | 1 | 412 | 1 | 412 | 0 | 731 | 100 | BAC0251\|mntH/yfeP\|sp\|P0A769\|MNTH_ECOL |
| 18754_chromosome | mntP/yebN | *Phytobacter diazotrophicus* | Pd-PT2 | JFDBPF_00471 | BAC0252\|mntP/yebN\|sp\|P76264\|MNTP_ECO | 82.258 | 186 | 33 | 0 | 1 | 186 | 1 | 186 | 8.51e-113 | 315 | 99 | BAC0252\|mntP/yebN\|sp\|P76264\|MNTP_ECO |
| 18754_chromosome | mntR | *Phytobacter diazotrophicus* | Pd-PT2 | JFDBPF_05563 | BAC0253\|mntR\|sp\|P0A9F1\|MNTR_ECOLI | 89.542 | 153 | 15 | 1 | 1 | 152 | 1 | 153 | 6,73E-81 | 269 | 97 | BAC0253\|mntR\|sp\|P0A9F1\|MNTR_ECOLI |
| 18754_chromosome | modA | *Phytobacter diazotrophicus* | Pd-PT2 | JFDBPF_05505 | BAC0609\|modA\|sp\|P37329\|MODA_ECOLI | 83.529 | 255 | 42 | 0 | 1 | 255 | 1 | 255 | 2,40E-144 | 441 | 99 | BAC0609\|modA\|sp\|P37329\|MODA_ECOLI |
| 18754_chromosome | modB | *Phytobacter diazotrophicus* | Pd-PT2 | JFDBPF_05506 | BAC0610\|modB\|sp\|P0AF01\|MODB_ECOLI | 91.703 | 229 | 19 | 0 | 1 | 229 | 1 | 229 | 1.23e-140 | 388 | 100 | BAC0610\|modB\|sp\|P0AF01\|MODB_ECOLI |
| 18754_chromosome | modC | *Phytobacter diazotrophicus* | Pd-PT2 | JFDBPF_05507 | BAC0611\|modC\|sp\|P09833\|MODC_ECOLI | 85.795 | 352 | 50 | 0 | 1 | 352 | 1 | 352 | 0 | 582 | 100 | BAC0611\|modC\|sp\|P09833\|MODC_ECOLI |
| 18754_chromosome | modE | *Phytobacter diazotrophicus* | Pd-PT2 | JFDBPF_05502 | BAC0608\|modE\|sp\|P0A9G8\|MODE_ECOLI | 82.443 | 262 | 46 | 0 | 1 | 262 | 1 | 262 | 6.65e-142 | 394 | 100 | BAC0608\|modE\|sp\|P0A9G8\|MODE_ECOLI |
| 18754_chromosome | ncrA | *Phytobacter diazotrophicus* | Pd-PT2 | JFDBPF_02441 | BAC0263\|ncrA\|tr\|Q06VT3\|Q06VT3_9BACT | 100 | 432 | 0 | 0 | 1 | 432 | 1 | 432 | 0 | 865 | 100 | BAC0263\|ncrA\|tr\|Q06VT3\|Q06VT3_9BACT |
| 18754_chromosome | ncrB | *Phytobacter diazotrophicus* | Pd-PT2 | JFDBPF_02442 | BAC0264\|ncrB\|tr\|Q06VT2\|Q06VT2_9BACT | 100 | 89 | 0 | 0 | 1 | 89 | 1 | 89 | 1.15e-61 | 177 | 100 | BAC0264\|ncrB\|tr\|Q06VT2\|Q06VT2_9BACT |
| 18754_chromosome | ncrC | *Phytobacter diazotrophicus* | Pd-PT2 | JFDBPF_02443 | BAC0265\|ncrC\|tr\|D5CKG5\|D5CKG5_ENTCC | 100 | 376 | 0 | 0 | 1 | 376 | 1 | 376 | 0 | 768 | 100 | BAC0265\|ncrC\|tr\|D5CKG5\|D5CKG5_ENTCC |
| 18754_chromosome | ncrY | *Phytobacter diazotrophicus* | Pd-PT2 | JFDBPF_02444 | BAC0266\|ncrY\|tr\|Q06VT0\|Q06VT0_9BACT | 100 | 136 | 0 | 0 | 1 | 136 | 5 | 140 | 1,67E-85 | 282 | 100 | BAC0266\|ncrY\|tr\|Q06VT0\|Q06VT0_9BACT |
| 18754_chromosome | nfsA | *Phytobacter diazotrophicus* | Pd-PT2 | JFDBPF_01663 | BAC0540\|nfsA\|sp\|P17117\|NFSA_ECOLI | 81.667 | 240 | 44 | 0 | 1 | 240 | 1 | 240 | 5,54E-129 | 397 | 100 | BAC0540\|nfsA\|sp\|P17117\|NFSA_ECOLI |
| 18754_chromosome | nikA | *Phytobacter diazotrophicus* | Pd-PT2 | JFDBPF_01047 | BAC0270\|nikA\|sp\|P33590\|NIKA_ECOLI | 80.88 | 523 | 100 | 0 | 1 | 523 | 2 | 524 | 0 | 899 | 100 | BAC0270\|nikA\|sp\|P33590\|NIKA_ECOLI |
| 18754_chromosome | nikB | *Phytobacter diazotrophicus* | Pd-PT2 | JFDBPF_01046 | BAC0271\|nikB\|sp\|P33591\|NIKB_ECOLI | 84.395 | 314 | 49 | 0 | 1 | 314 | 1 | 314 | 0 | 549 | 100 | BAC0271\|nikB\|sp\|P33591\|NIKB_ECOLI |
| 18754_chromosome | nikC | *Phytobacter diazotrophicus* | Pd-PT2 | JFDBPF_01045 | BAC0272\|nikC\|sp\|P0AFA9\|NIKC_ECOLI | 84.477 | 277 | 43 | 0 | 1 | 277 | 1 | 277 | 5.59e-163 | 449 | 100 | BAC0272\|nikC\|sp\|P0AFA9\|NIKC_ECOLI |
| 18754_chromosome | nikR | *Phytobacter diazotrophicus* | Pd-PT2 | JFDBPF_01042 | BAC0275\|nikR\|sp\|P0A6Z6\|NIKR_ECOLI | 82.576 | 132 | 23 | 0 | 1 | 132 | 1 | 132 | 1.74e-68 | 199 | 89 | BAC0275\|nikR\|sp\|P0A6Z6\|NIKR_ECOLI |
| 18754_chromosome | oqxA | *Phytobacter diazotrophicus* | Pd-PT2 | JFDBPF_04844 | BAC0294\|oqxA\|tr\|Q69HW3\|Q69HW3_ECOLX | 90.537 | 391 | 37 | 0 | 1 | 391 | 1 | 391 | 0 | 683 | 100 | BAC0294\|oqxA\|tr\|Q69HW3\|Q69HW3_ECOLX |
| 18754_chromosome | oqxB | *Phytobacter diazotrophicus* | Pd-PT2 | JFDBPF_04843 | BAC0295\|oqxB\|tr\|Q69HW2\|Q69HW2_ECOLX | 96.952 | 1050 | 32 | 0 | 1 | 1050 | 1 | 1050 | 0 | 2056 | 100 | BAC0295\|oqxB\|tr\|Q69HW2\|Q69HW2_ECOLX |
| 18754_chromosome | ostA/lptD | *Phytobacter diazotrophicus* | Pd-PT2 | JFDBPF_05352 | BAC0296\|ostA/lptD\|sp\|P31554\|LPTD_ECOLI | 81.783 | 785 | 138 | 4 | 9 | 789 | 1 | 784 | 0 | 1358 | 99 | BAC0296\|ostA/lptD\|sp\|P31554\|LPTD_ECOLI |
| 18754_chromosome | oxyRkp | *Phytobacter diazotrophicus* | Pd-PT2 | JFDBPF_03351 | BAC0536\|oxyRkp\|tr\|C4WZN6\|C4WZN6_KLE | 97.705 | 305 | 7 | 0 | 1 | 305 | 1 | 305 | 0 | 611 | 100 | BAC0536\|oxyRkp\|tr\|C4WZN6\|C4WZN6_KLEP |
| 18754_chromosome | pcoA | *Phytobacter diazotrophicus* | Pd-PT2 | JFDBPF_00200 | BAC0303\|pcoA\|sp\|Q47452\|PCOA_ECOLX | 100 | 605 | 0 | 0 | 1 | 605 | 1 | 605 | 0 | 1255 | 100 | BAC0303\|pcoA\|sp\|Q47452\|PCOA_ECOLX |
| 18754_chromosome | pcoB | *Phytobacter diazotrophicus* | Pd-PT2 | JFDBPF_00199 | BAC0304\|pcoB\|sp\|Q47453\|PCOB_ECOLX | 99.662 | 296 | 1 | 0 | 3 | 298 | 1 | 296 | 0 | 605 | 99 | BAC0304\|pcoB\|sp\|Q47453\|PCOB_ECOLX |
| 18754_chromosome | pcoC | *Phytobacter diazotrophicus* | Pd-PT2 | JFDBPF_00198 | BAC0305\|pcoC\|sp\|Q47454\|PCOC_ECOLX | 100 | 126 | 0 | 0 | 1 | 126 | 1 | 126 | 1,04E-75 | 256 | 100 | BAC0305\|pcoC\|sp\|Q47454\|PCOC_ECOLX |
| 18754_chromosome | pcoD | *Phytobacter diazotrophicus* | Pd-PT2 | JFDBPF_00197 | BAC0306\|pcoD\|sp\|Q47455\|PCOD_ECOLX | 100 | 309 | 0 | 0 | 1 | 309 | 1 | 309 | 0 | 612 | 100 | BAC0306\|pcoD\|sp\|Q47455\|PCOD_ECOLX |
| 18754_chromosome | pcoE | *Phytobacter diazotrophicus* | Pd-PT2 | JFDBPF_00194 | BAC0307\|pcoE\|sp\|Q47459\|PCOE_ECOLX | 90.972 | 144 | 13 | 0 | 1 | 144 | 1 | 144 | 1.94e-83 | 237 | 100 | BAC0307\|pcoE\|sp\|Q47459\|PCOE_ECOLX |
| 18754_chromosome | pcoR | *Phytobacter diazotrophicus* | Pd-PT2 | JFDBPF_00196 | BAC0308\|pcoR\|sp\|Q47456\|PCOR_ECOLX | 100 | 226 | 0 | 0 | 1 | 226 | 1 | 226 | 6,75E-153 | 457 | 100 | BAC0308\|pcoR\|sp\|Q47456\|PCOR_ECOLX |
| 18754_chromosome | pcoS | *Phytobacter diazotrophicus* | Pd-PT2 | JFDBPF_00195 | BAC0309\|pcoS\|sp\|Q47457\|PCOS_ECOLX | 98.712 | 466 | 6 | 0 | 1 | 466 | 1 | 466 | 0 | 945 | 100 | BAC0309\|pcoS\|sp\|Q47457\|PCOS_ECOLX |
| 18754_chromosome | phoB | *Phytobacter diazotrophicus* | Pd-PT2 | JFDBPF_02203 | BAC0530\|phoB\|tr\|C4X6T6\|C4X6T6_KLEPN | 90.991 | 222 | 20 | 0 | 1 | 222 | 15 | 236 | 3,26E-136 | 417 | 99 | BAC0530\|phoB\|tr\|C4X6T6\|C4X6T6_KLEPN |
| 18754_chromosome | phoR | *Phytobacter diazotrophicus* | Pd-PT2 | JFDBPF_02204 | BAC0531\|phoR\|tr\|C4X6T5\|C4X6T5_KLEPN | 81.59 | 478 | 87 | 1 | 1 | 477 | 5 | 482 | 0 | 827 | 99 | BAC0531\|phoR\|tr\|C4X6T5\|C4X6T5_KLEPN |
| 18754_chromosome | pitA | *Phytobacter diazotrophicus* | Pd-PT2 | JFDBPF_03851 | BAC0312\|pitA\|sp\|P0AFJ7\|PITA_ECOLI | 85.972 | 499 | 69 | 1 | 1 | 498 | 1 | 499 | 0 | 846 | 100 | BAC0312\|pitA\|sp\|P0AFJ7\|PITA_ECOLI |
| 18754_chromosome | pstA | *Phytobacter diazotrophicus* | Pd-PT2 | JFDBPF_04211 | BAC0315\|pstA\|sp\|P07654\|PSTA_ECOLI | 91.525 | 295 | 25 | 0 | 1 | 295 | 1 | 295 | 0 | 544 | 100 | BAC0315\|pstA\|sp\|P07654\|PSTA_ECOLI |
| 18754_chromosome | pstB | *Phytobacter diazotrophicus* | Pd-PT2 | JFDBPF_04210 | BAC0316\|pstB\|sp\|P0AAH0\|PSTB_ECOLI | 97.276 | 257 | 7 | 0 | 1 | 257 | 1 | 257 | 0 | 526 | 100 | BAC0316\|pstB\|sp\|P0AAH0\|PSTB_ECOLI |
| 18754_chromosome | pstC | *Phytobacter diazotrophicus* | Pd-PT2 | JFDBPF_04212 | BAC0317\|pstC\|sp\|P0AGH8\|PSTC_ECOLI | 94.984 | 319 | 16 | 0 | 1 | 319 | 1 | 319 | 0 | 594 | 100 | BAC0317\|pstC\|sp\|P0AGH8\|PSTC_ECOLI |
| 18754_chromosome | pstS | *Phytobacter diazotrophicus* | Pd-PT2 | JFDBPF_04213 | BAC0318\|pstS\|sp\|P0AG82\|PSTS_ECOLI | 87.861 | 346 | 42 | 0 | 1 | 346 | 1 | 346 | 0 | 602 | 100 | BAC0318\|pstS\|sp\|P0AG82\|PSTS_ECOLI |
| 18754_chromosome | rcnR/yohL | *Phytobacter diazotrophicus* | Pd-PT2 | JFDBPF_03185 | BAC0332\|rcnR/yohL\|sp\|P64530\|RCNR_ECO | 87.778 | 90 | 11 | 0 | 1 | 90 | 1 | 90 | 2,23E-39 | 161 | 100 | BAC0332\|rcnR/yohL\|sp\|P64530\|RCNR_ECOL |
| 18754_chromosome | robA | *Phytobacter diazotrophicus* | Pd-PT2 | JFDBPF_01759 | BAC0334\|robA\|sp\|P0ACI0\|ROB_ECOLI | 81.661 | 289 | 53 | 0 | 1 | 289 | 1 | 289 | 0 | 496 | 100 | BAC0334\|robA\|sp\|P0ACI0\|ROB_ECOLI |
| 18754_chromosome | rpoS | *Phytobacter diazotrophicus* | Pd-PT2 | JFDBPF_01130 | BAC0335\|rpoS\|sp\|P35540\|RPOS_SHIFL | 98.788 | 330 | 4 | 0 | 1 | 330 | 1 | 330 | 0 | 652 | 100 | BAC0335\|rpoS\|sp\|P35540\|RPOS_SHIFL |
| 18754_chromosome | silA | *Phytobacter diazotrophicus* | Pd-PT2 | JFDBPF_00207 | BAC0341\|silA\|sp\|Q9ZHC9\|SILA_SALTM | 99.237 | 1048 | 8 | 0 | 1 | 1048 | 1 | 1048 | 0 | 2106 | 100 | BAC0341\|silA\|sp\|Q9ZHC9\|SILA_SALTM |
| 18754_chromosome | silB | *Phytobacter diazotrophicus* | Pd-PT2 | JFDBPF_00208 | BAC0342\|silB\|sp\|Q9ZHD0\|SILB_SALTM | 96.977 | 430 | 13 | 0 | 1 | 430 | 1 | 430 | 0 | 862 | 100 | BAC0342\|silB\|sp\|Q9ZHD0\|SILB_SALTM |
| 18754_chromosome | silC | *Phytobacter diazotrophicus* | Pd-PT2 | JFDBPF_00210 | BAC0343\|silC\|sp\|Q9ZHD2\|SILC_SALTM | 99.349 | 461 | 3 | 0 | 1 | 461 | 1 | 461 | 0 | 931 | 100 | BAC0343\|silC\|sp\|Q9ZHD2\|SILC_SALTM |
| 18754_chromosome | silE | *Phytobacter diazotrophicus* | Pd-PT2 | JFDBPF_00213 | BAC0344\|silE\|sp\|Q9Z4N3\|SILE_SALTM | 92.308 | 143 | 11 | 0 | 1 | 143 | 1 | 143 | 6,07E-81 | 268 | 100 | BAC0344\|silE\|sp\|Q9Z4N3\|SILE_SALTM |
| 18754_chromosome | silF | *Phytobacter diazotrophicus* | Pd-PT2 | JFDBPF_00209 | tr\|R4WBT7\|R4WBT7_KLEPN | 99.145 | 117 | 1 | 0 | 1 | 117 | 1 | 117 | 1.41e-84 | 237 | 100 | tr\|R4WBT7\|R4WBT7_KLEPN |
| 18754_chromosome | silP | *Phytobacter diazotrophicus* | Pd-PT2 | JFDBPF_00205 | BAC0346\|silP\|sp\|Q9ZHC7\|SILP_SALTM | 96.324 | 816 | 27 | 2 | 1 | 815 | 11 | 824 | 0 | 1590 | 100 | BAC0346\|silP\|sp\|Q9ZHC7\|SILP_SALTM |
| 18754_chromosome | silR | *Phytobacter diazotrophicus* | Pd-PT2 | JFDBPF_00211 | BAC0347\|silR\|sp\|Q9ZHD3\|SILR_SALTM | 95.175 | 228 | 9 | 2 | 1 | 226 | 1 | 228 | 1,20E-138 | 424 | 100 | BAC0347\|silR\|sp\|Q9ZHD3\|SILR_SALTM |
| 18754_chromosome | silS | *Phytobacter diazotrophicus* | Pd-PT2 | JFDBPF_00212 | BAC0348\|silS\|sp\|Q9ZHD4\|SILS_SALTM | 93.737 | 495 | 27 | 3 | 1 | 491 | 1 | 495 | 0 | 932 | 100 | BAC0348\|silS\|sp\|Q9ZHD4\|SILS_SALTM |
| 18754_chromosome | smdA | *Phytobacter diazotrophicus* | Pd-PT2 | JFDBPF_02070 | BAC0353\|smdA\|tr\|A7VN01\|A7VN01_SERMA | 81.261 | 587 | 110 | 0 | 1 | 587 | 1 | 587 | 0 | 951 | 100 | BAC0353\|smdA\|tr\|A7VN01\|A7VN01_SERMA |
| 18754_chromosome | sodA | *Phytobacter diazotrophicus* | Pd-PT2 | JFDBPF_03410 | BAC0368\|sodA\|sp\|P00448\|SODM_ECOLI | 97.087 | 206 | 6 | 0 | 1 | 206 | 1 | 206 | 1,32E-136 | 417 | 100 | BAC0368\|sodA\|sp\|P00448\|SODM_ECOLI |
| 18754_chromosome | sodB | *Phytobacter diazotrophicus* | Pd-PT2 | JFDBPF_03967 | BAC0707\|sodB\|sp\|P0AGD3\|SODF_ECOLI | 90.674 | 193 | 18 | 0 | 1 | 193 | 1 | 193 | 2,05E-117 | 367 | 100 | BAC0707\|sodB\|sp\|P0AGD3\|SODF_ECOLI |
| 18754_chromosome | soxR | *Phytobacter diazotrophicus* | Pd-PT2 | JFDBPF_02884 | BAC0370\|soxR\|sp\|P0ACS2\|SOXR_ECOLI | 88.816 | 152 | 17 | 0 | 1 | 152 | 1 | 152 | 7,89E-86 | 281 | 100 | BAC0370\|soxR\|sp\|P0ACS2\|SOXR_ECOLI |
| 18754_chromosome | soxS | *Phytobacter diazotrophicus* | Pd-PT2 | JFDBPF_02885 | BAC0371\|soxS\|sp\|P0A9E2\|SOXS_ECOLI | 90.476 | 105 | 10 | 0 | 1 | 105 | 1 | 105 | 3.8e-69 | 197 | 98 | BAC0371\|soxS\|sp\|P0A9E2\|SOXS_ECOLI |
| 18754_chromosome | sugE | *Phytobacter diazotrophicus* | Pd-PT2 | JFDBPF_00981 | BAC0378\|sugE\|sp\|P69937\|SUGE_ECOLI | 87.5 | 104 | 13 | 0 | 1 | 104 | 1 | 104 | 3.32e-59 | 172 | 99 | BAC0378\|sugE\|sp\|P69937\|SUGE_ECOLI |
| 18754_chromosome | tolC | *Phytobacter diazotrophicus* | Pd-PT2 | JFDBPF_02711 | BAC0393\|tolC\|sp\|P02930\|TOLC_ECOLI | 86.57 | 484 | 61 | 2 | 1 | 480 | 1 | 484 | 0 | 823 | 99 | BAC0393\|tolC\|sp\|P02930\|TOLC_ECOLI |
| 18754_chromosome | ychH | *Phytobacter diazotrophicus* | Pd-PT2 | JFDBPF_05659 | BAC0434\|ychH\|sp\|P0AB49\|YCHH_ECOLI | 86.957 | 92 | 11 | 1 | 1 | 91 | 1 | 92 | 1,89E-30 | 139 | 100 | BAC0434\|ychH\|sp\|P0AB49\|YCHH_ECOLI |
| 18754_chromosome | yieF | *Phytobacter diazotrophicus* | Pd-PT2 | JFDBPF_04203 | BAC0541\|yieF\|sp\|P0AGE6\|YIEF_ECOLI | 86.631 | 187 | 25 | 0 | 1 | 187 | 1 | 187 | 2.62e-122 | 338 | 99 | BAC0541\|yieF\|sp\|P0AGE6\|YIEF_ECOLI |
| 18754_chromosome | zntR/yhdM | *Phytobacter diazotrophicus* | Pd-PT2 | JFDBPF_03801 | BAC0462\|zntR/yhdM\|sp\|P0ACS5\|ZNTR_ECO | 86.861 | 137 | 18 | 0 | 1 | 137 | 1 | 137 | 9.85e-90 | 252 | 99 | BAC0462\|zntR/yhdM\|sp\|P0ACS5\|ZNTR_ECO |
| 18754_chromosome | znuB/yebI | *Phytobacter diazotrophicus* | Pd-PT2 | JFDBPF_00935 | BAC0464\|znuB/yebI\|sp\|P39832\|ZNUB_ECOL | 93.487 | 261 | 17 | 0 | 1 | 261 | 1 | 261 | 2,13E-159 | 479 | 100 | BAC0464\|znuB/yebI\|sp\|P39832\|ZNUB_ECOLI |
| 18754_chromosome | znuC/yebM | *Phytobacter diazotrophicus* | Pd-PT2 | JFDBPF_00934 | BAC0465\|znuC/yebM\|sp\|P0A9X1\|ZNUC_EC | 88.4 | 250 | 29 | 0 | 1 | 250 | 1 | 250 | 5,21E-150 | 452 | 99 | BAC0465\|znuC/yebM\|sp\|P0A9X1\|ZNUC_ECO |
| 18754_chromosome | zraR/hydH | *Phytobacter diazotrophicus* | Pd-PT2 | JFDBPF_03094 | BAC0467\|zraR/hydH\|sp\|P14375\|ZRAR_ECO | 83.521 | 443 | 71 | 1 | 1 | 443 | 1 | 441 | 0 | 746 | 100 | BAC0467\|zraR/hydH\|sp\|P14375\|ZRAR_ECOL |
| 18754_chromosome | zraR/hydH | *Phytobacter diazotrophicus* | Pd-PT2 | JFDBPF_03461 | BAC0467\|zraR/hydH\|sp\|P14375\|ZRAR_ECO | 87.5 | 8 | 1 | 0 | 6 | 13 | 320 | 327 | 6 | 18.1 | 93 | BAC0467\|zraR/hydH\|sp\|P14375\|ZRAR_ECOL |
| 18754_chromosome | zupT/ygiE | *Phytobacter diazotrophicus* | Pd-PT2 | JFDBPF_02715 | BAC0469\|zupT/ygiE\|sp\|P0A8H3\|ZUPT_ECO | 88.803 | 259 | 27 | 1 | 1 | 259 | 1 | 257 | 9,00E-142 | 431 | 100 | BAC0469\|zupT/ygiE\|sp\|P0A8H3\|ZUPT_ECOL |
| 18754_chromosome | zur/yjbK | *Phytobacter diazotrophicus* | Pd-PT2 | JFDBPF_02904 | BAC0470\|zur/yjbK\|sp\|P0AC51\|ZUR_ECOLI | 88.304 | 171 | 20 | 0 | 1 | 171 | 1 | 171 | 2.17e-114 | 317 | 100 | BAC0470\|zur/yjbK\|sp\|P0AC51\|ZUR_ECOLI |
| 18791_chromosome | acrA | *Phytobacter diazotrophicus* | Pd-PT2 | EJHDIJ_04064 | BAC0005\|acrA\|sp\|P0AE06\|ACRA_ECOLI | 84.171 | 398 | 62 | 1 | 1 | 398 | 1 | 397 | 0 | 642 | 100 | BAC0005\|acrA\|sp\|P0AE06\|ACRA_ECOLI |
| 18791_chromosome | acrB | *Phytobacter diazotrophicus* | Pd-PT2 | EJHDIJ_04065 | BAC0006\|acrB\|sp\|P31224\|ACRB_ECOLI | 89.323 | 1049 | 112 | 0 | 1 | 1049 | 1 | 1049 | 0 | 1909 | 100 | BAC0006\|acrB\|sp\|P31224\|ACRB_ECOLI |
| 18791_chromosome | acrD | *Phytobacter diazotrophicus* | Pd-PT2 | EJHDIJ_04660 | BAC0563\|acrD\|tr\|Q8ZN77\|Q8ZN77_SALTY | 90.821 | 1035 | 95 | 0 | 1 | 1035 | 1 | 1035 | 0 | 1950 | 99 | BAC0563\|acrD\|tr\|Q8ZN77\|Q8ZN77_SALTY |
| 18791_chromosome | actP/yjcG | *Phytobacter diazotrophicus* | Pd-PT2 | EJHDIJ_00977 | BAC0564\|actP/yjcG\|sp\|P32705\|ACTP_ECOL | 90.893 | 549 | 50 | 0 | 1 | 549 | 1 | 549 | 0 | 1010 | 100 | BAC0564\|actP/yjcG\|sp\|P32705\|ACTP_ECOLI |
| 18791_chromosome | arsB | *Phytobacter diazotrophicus* | Pd-PT2 | EJHDIJ_05522 | BAC0577\|arsB\|sp\|P74985\|ARSB_YEREN | 90.676 | 429 | 40 | 0 | 1 | 429 | 1 | 429 | 0 | 767 | 100 | BAC0577\|arsB\|sp\|P74985\|ARSB_YEREN |
| 18791_chromosome | arsC | *Phytobacter diazotrophicus* | Pd-PT2 | EJHDIJ_03704 | BAC0584\|arsC\|sp\|O50595\|ARSC_ACIMA | 92.199 | 141 | 11 | 0 | 1 | 141 | 1 | 141 | 1,37E-79 | 267 | 100 | BAC0584\|arsC\|sp\|O50595\|ARSC_ACIMA |
| 18791_chromosome | arsC | *Phytobacter diazotrophicus* | Pd-PT2 | EJHDIJ_05523 | BAC0584\|arsC\|sp\|O50595\|ARSC_ACIMA | 83.688 | 141 | 23 | 0 | 1 | 141 | 1 | 141 | 8.91e-92 | 258 | 100 | BAC0584\|arsC\|sp\|O50595\|ARSC_ACIMA |
| 18791_chromosome | arsH | *Phytobacter diazotrophicus* | Pd-PT2 | EJHDIJ_05520 | BAC0034\|arsH\|tr\|E8PS81\|E8PS81_YERPE | 91.81 | 232 | 19 | 0 | 1 | 232 | 1 | 232 | 2.06e-164 | 449 | 100 | BAC0034\|arsH\|tr\|E8PS81\|E8PS81_YERPE |
| 18791_chromosome | arsR | *Phytobacter diazotrophicus* | Pd-PT2 | EJHDIJ_05521 | BAC0588\|arsR\|tr\|P74986\|P74986_YEREN | 82.178 | 101 | 17 | 1 | 1 | 100 | 1 | 101 | 6.64e-59 | 172 | 94 | BAC0588\|arsR\|tr\|P74986\|P74986_YEREN |
| 18791_chromosome | baeR | *Phytobacter diazotrophicus* | Pd-PT2 | EJHDIJ_03201 | BAC0039\|baeR\|sp\|P69228\|BAER_ECOLI | 93.333 | 240 | 16 | 0 | 1 | 240 | 1 | 240 | 2,21E-152 | 459 | 100 | BAC0039\|baeR\|sp\|P69228\|BAER_ECOLI |
| 18791_chromosome | bcr | *Phytobacter diazotrophicus* | Pd-PT2 | EJHDIJ_00835 | BAC0041\|bcr\|sp\|P28246\|BCR_ECOLI | 85.859 | 396 | 56 | 0 | 1 | 396 | 1 | 396 | 0 | 661 | 99 | BAC0041\|bcr\|sp\|P28246\|BCR_ECOLI |
| 18791_chromosome | bhsA/ycfR/com | *Phytobacter diazotrophicus* | Pd-PT2 | EJHDIJ_03872 | BAC0049\|bhsA/ycfR/comC\|sp\|P0AB40\|BHSA | 80 | 85 | 17 | 0 | 1 | 85 | 1 | 85 | 3,83E-31 | 140 | 100 | BAC0049\|bhsA/ycfR/comC\|sp\|P0AB40\|BHSA_ |
| 18791_chromosome | chrA | *Phytobacter diazotrophicus* | Pd-PT2 | EJHDIJ_04235 | tr\|A0ABN6LZT4\|A0ABN6LZT4_9ENTR | 100 | 459 | 0 | 0 | 1 | 459 | 1 | 459 | 0 | 901 | 100 | tr\|A0ABN6LZT4\|A0ABN6LZT4_9ENTR |
| 18791_chromosome | chrB | *Phytobacter diazotrophicus* | Pd-PT2 | EJHDIJ_04236 | tr\|A0ABN6LZX9\|A0ABN6LZX9_9ENTR | 100 | 325 | 0 | 0 | 1 | 325 | 1 | 325 | 0 | 665 | 100 | tr\|A0ABN6LZX9\|A0ABN6LZX9_9ENTR |
| 18791_chromosome | copA | *Phytobacter diazotrophicus* | Pd-PT2 | EJHDIJ_04043 | BAC0725\|copA\|sp\|Q59385\|COPA_ECOLI | 84.772 | 834 | 126 | 1 | 1 | 833 | 1 | 834 | 0 | 1390 | 100 | BAC0725\|copA\|sp\|Q59385\|COPA_ECOLI |
| 18791_chromosome | corA | *Phytobacter diazotrophicus* | Pd-PT2 | EJHDIJ_01862 | BAC0641\|corA\|sp\|P0A2R8\|CORA_SALTY | 95.253 | 316 | 15 | 0 | 1 | 316 | 1 | 316 | 0 | 616 | 100 | BAC0641\|corA\|sp\|P0A2R8\|CORA_SALTY |
| 18791_chromosome | corC | *Phytobacter diazotrophicus* | Pd-PT2 | EJHDIJ_03024 | BAC0088\|corC\|sp\|P0A2L3\|CORC_SALTY | 93.493 | 292 | 18 | 1 | 1 | 291 | 1 | 292 | 0 | 526 | 100 | BAC0088\|corC\|sp\|P0A2L3\|CORC_SALTY |
| 18791_chromosome | corD | *Phytobacter diazotrophicus* | Pd-PT2 | EJHDIJ_05284 | BAC0644\|corD\|sp\|Q56017\|APAG_SALTY | 85.6 | 125 | 18 | 0 | 1 | 125 | 1 | 125 | 1,25E-61 | 221 | 100 | BAC0644\|corD\|sp\|Q56017\|APAG_SALTY |
| 18791_chromosome | cpxA | *Phytobacter diazotrophicus* | Pd-PT2 | EJHDIJ_04699 | BAC0532\|cpxA\|tr\|C4WZK5\|C4WZK5_KLEPN | 94.53 | 457 | 25 | 0 | 1 | 457 | 1 | 457 | 0 | 822 | 100 | BAC0532\|cpxA\|tr\|C4WZK5\|C4WZK5_KLEPN |
| 18791_chromosome | cpxR | *Phytobacter diazotrophicus* | Pd-PT2 | EJHDIJ_04700 | BAC0533\|cpxR\|tr\|C4WZK6\|C4WZK6_KLEPN | 96.121 | 232 | 9 | 0 | 1 | 232 | 1 | 232 | 4.62e-155 | 425 | 100 | BAC0533\|cpxR\|tr\|C4WZK6\|C4WZK6_KLEPN |
| 18791_chromosome | cueR/ybbI | *Phytobacter diazotrophicus* | Pd-PT2 | EJHDIJ_04042 | BAC0105\|cueR/ybbI\|sp\|P0A9G4\|CUER_ECO | 84.328 | 134 | 21 | 0 | 1 | 134 | 1 | 134 | 2.51e-86 | 243 | 97 | BAC0105\|cueR/ybbI\|sp\|P0A9G4\|CUER_ECOL |

| | | | | | | | | | | | | | | | | | |
|---|---|---|---|---|---|---|---|---|---|---|---|---|---|---|---|---|---|
| 18791_chromosome | cutA | *Phytobacter diazotrophicus* | Pd-PT2 | EJHDIJ_00082 | BAC0113\|cutA\|sp\|P69488\|CUTA_ECOLI | 80.392 | 102 | 20 | 0 | 6 | 107 | 11 | 112 | 8.94e-61 | 177 | 95 | BAC0113\|cutA\|sp\|P69488\|CUTA_ECOLI |
| 18791_chromosome | cutE/lnt | *Phytobacter diazotrophicus* | Pd-PT2 | EJHDIJ_03025 | BAC0115\|cutE/lnt\|sp\|P23930\|LNT_ECOLI | 83.203 | 512 | 86 | 0 | 1 | 512 | 1 | 512 | 0 | 880 | 100 | BAC0115\|cutE/lnt\|sp\|P23930\|LNT_ECOLI |
| 18791_chromosome | dsbA | *Phytobacter diazotrophicus* | Pd-PT2 | EJHDIJ_01454 | BAC0136\|dsbA\|sp\|P0AEG4\|DSBA_ECOLI | 80.769 | 208 | 39 | 1 | 1 | 207 | 1 | 208 | 3,51E-114 | 360 | 100 | BAC0136\|dsbA\|sp\|P0AEG4\|DSBA_ECOLI |
| 18791_chromosome | dsbB | *Phytobacter diazotrophicus* | Pd-PT2 | EJHDIJ_01779 | BAC0137\|dsbB\|sp\|P0A6M2\|DSBB_ECOLI | 82.955 | 176 | 30 | 0 | 1 | 176 | 1 | 176 | 1.18e-112 | 313 | 100 | BAC0137\|dsbB\|sp\|P0A6M2\|DSBB_ECOLI |
| 18791_chromosome | dsbC | *Phytobacter diazotrophicus* | Pd-PT2 | EJHDIJ_00544 | BAC0138\|dsbC\|sp\|P0AEG6\|DSBC_ECOLI | 82.278 | 237 | 41 | 1 | 1 | 237 | 1 | 236 | 1.87e-149 | 411 | 100 | BAC0138\|dsbC\|sp\|P0AEG6\|DSBC_ECOLI |
| 18791_chromosome | emmdR | *Phytobacter diazotrophicus* | Pd-PT2 | EJHDIJ_05678 | BAC0146\|emmdR\|tr\|D5CJ69\|D5CJ69_ENTC | 89.542 | 459 | 48 | 0 | 1 | 459 | 1 | 459 | 0 | 825 | 99 | BAC0146\|emmdR\|tr\|D5CJ69\|D5CJ69_ENTCC |
| 18791_chromosome | emrA | *Phytobacter diazotrophicus* | Pd-PT2 | EJHDIJ_01238 | BAC0147\|emrA\|sp\|P27303\|EMRA_ECOLI | 83.077 | 390 | 66 | 0 | 1 | 390 | 1 | 390 | 0 | 659 | 100 | BAC0147\|emrA\|sp\|P27303\|EMRA_ECOLI |
| 18791_chromosome | emrB | *Phytobacter diazotrophicus* | Pd-PT2 | EJHDIJ_01239 | BAC0148\|emrB\|sp\|P0AEJ0\|EMRB_ECOLI | 94.024 | 502 | 30 | 0 | 1 | 502 | 1 | 502 | 0 | 939 | 98 | BAC0148\|emrB\|sp\|P0AEJ0\|EMRB_ECOLI |
| 18791_chromosome | emrD | *Phytobacter diazotrophicus* | Pd-PT2 | EJHDIJ_04471 | BAC0149\|emrD\|sp\|P31442\|EMRD_ECOLI | 82.564 | 390 | 68 | 0 | 1 | 390 | 1 | 390 | 0 | 567 | 94 | BAC0149\|emrD\|sp\|P31442\|EMRD_ECOLI |
| 18791_chromosome | emrR | *Phytobacter diazotrophicus* | Pd-PT2 | EJHDIJ_01237 | BAC0559\|emrR\|sp\|P0ACR9\|MPRA_ECOLI | 91.429 | 175 | 15 | 0 | 1 | 175 | 1 | 175 | 1,52E-105 | 335 | 99 | BAC0559\|emrR\|sp\|P0ACR9\|MPRA_ECOLI |
| 18791_chromosome | fabI | *Phytobacter diazotrophicus* | Pd-PT2 | EJHDIJ_00152 | BAC0156\|fabI\|sp\|P0AEK4\|FABI_ECOLI | 93.893 | 262 | 16 | 0 | 1 | 262 | 1 | 262 | 0 | 510 | 100 | BAC0156\|fabI\|sp\|P0AEK4\|FABI_ECOLI |
| 18791_chromosome | fieF/yiip | *Phytobacter diazotrophicus* | Pd-PT2 | EJHDIJ_04702 | BAC0167\|fieF/yiip\|sp\|P69380\|FIEF_ECOLI | 88.356 | 292 | 34 | 0 | 1 | 292 | 1 | 292 | 0 | 516 | 99 | BAC0167\|fieF/yiip\|sp\|P69380\|FIEF_ECOLI |
| 18791_chromosome | glpF | *Phytobacter diazotrophicus* | Pd-PT2 | EJHDIJ_04715 | BAC0181\|glpF\|sp\|P0AER0\|GLPF_ECOLI | 89.362 | 282 | 29 | 1 | 1 | 282 | 1 | 281 | 0 | 515 | 100 | BAC0181\|glpF\|sp\|P0AER0\|GLPF_ECOLI |
| 18791_chromosome | ibpA | *Phytobacter diazotrophicus* | Pd-PT2 | EJHDIJ_04461 | BAC0194\|ibpA\|sp\|P0C054\|IBPA_ECOLI | 94.161 | 137 | 8 | 0 | 1 | 137 | 1 | 137 | 9,34E-80 | 265 | 100 | BAC0194\|ibpA\|sp\|P0C054\|IBPA_ECOLI |
| 18791_chromosome | ibpB | *Phytobacter diazotrophicus* | Pd-PT2 | EJHDIJ_04462 | BAC0195\|ibpB\|sp\|P0C058\|IBPB_ECOLI | 80.986 | 142 | 27 | 0 | 1 | 142 | 1 | 142 | 2,54E-70 | 244 | 100 | BAC0195\|ibpB\|sp\|P0C058\|IBPB_ECOLI |
| 18791_chromosome | iclR | *Phytobacter diazotrophicus* | Pd-PT2 | EJHDIJ_01617 | BAC0196\|iclR\|sp\|P16528\|ICLR_ECOLI | 87.591 | 274 | 34 | 0 | 1 | 274 | 1 | 274 | 0 | 497 | 99 | BAC0196\|iclR\|sp\|P16528\|ICLR_ECOLI |
| 18791_chromosome | kexD | *Phytobacter diazotrophicus* | Pd-PT2 | EJHDIJ_03637 | BAC0492\|kexD\|tr\|A6TA71\|A6TA71_KLEP7 | 86.017 | 1037 | 145 | 0 | 1 | 1037 | 1 | 1037 | 0 | 1835 | 99 | BAC0492\|kexD\|tr\|A6TA71\|A6TA71_KLEP7 |
| 18791_chromosome | kpnE | *Phytobacter diazotrophicus* | Pd-PT2 | EJHDIJ_03684 | BAC0476\|kpnE\|tr\|C4X7Z3\|C4X7Z3_KLEPN | 81.667 | 120 | 22 | 0 | 1 | 120 | 1 | 120 | 1.63e-65 | 189 | 100 | BAC0476\|kpnE\|tr\|C4X7Z3\|C4X7Z3_KLEPN |
| 18791_chromosome | kpnF | *Phytobacter diazotrophicus* | Pd-PT2 | EJHDIJ_03683 | BAC0477\|kpnF\|tr\|C4X7Z4\|C4X7Z4_KLEPN | 83.486 | 109 | 18 | 0 | 1 | 109 | 1 | 109 | 6.4e-63 | 182 | 100 | BAC0477\|kpnF\|tr\|C4X7Z4\|C4X7Z4_KLEPN |
| 18791_chromosome | kpnO | *Phytobacter diazotrophicus* | Pd-PT2 | EJHDIJ_00853 | BAC0529\|kpnO\|tr\|C4XBC3\|C4XBC3_KLEPN | 82.667 | 375 | 53 | 3 | 1 | 373 | 1 | 365 | 0 | 607 | 100 | BAC0529\|kpnO\|tr\|C4XBC3\|C4XBC3_KLEPN |
| 18791_chromosome | marA | *Phytobacter diazotrophicus* | Pd-PT2 | EJHDIJ_01380 | BAC0560\|marA\|sp\|P0ACH5\|MARA_ECOLI | 92.126 | 127 | 10 | 0 | 1 | 127 | 1 | 127 | 2,63E-71 | 245 | 100 | BAC0560\|marA\|sp\|P0ACH5\|MARA_ECOLI |
| 18791_chromosome | marR | *Phytobacter diazotrophicus* | Pd-PT2 | EJHDIJ_01379 | BAC0561\|marR\|sp\|P27245\|MARR_ECOLI | 87.5 | 144 | 18 | 0 | 11 | 154 | 1 | 144 | 5,68E-79 | 266 | 94 | BAC0561\|marR\|sp\|P27245\|MARR_ECOLI |
| 18791_chromosome | mdfA/cmr | *Phytobacter diazotrophicus* | Pd-PT2 | EJHDIJ_02689 | BAC0208\|mdfA/cmr\|sp\|P0AEY8\|MDFA_ECO | 87.286 | 409 | 52 | 0 | 1 | 409 | 1 | 409 | 0 | 716 | 99 | BAC0208\|mdfA/cmr\|sp\|P0AEY8\|MDFA_ECOL |
| 18791_chromosome | mdtB/yegN | *Phytobacter diazotrophicus* | Pd-PT2 | EJHDIJ_03205 | BAC0211\|mdtB/yegN\|sp\|P76398\|MDTB_ECO | 90.288 | 1040 | 101 | 0 | 1 | 1040 | 1 | 1040 | 0 | 1839 | 100 | BAC0211\|mdtB/yegN\|sp\|P76398\|MDTB_ECOL |
| 18791_chromosome | mdtC/yegO | *Phytobacter diazotrophicus* | Pd-PT2 | EJHDIJ_03204 | BAC0212\|mdtC/yegO\|sp\|P76399\|MDTC_ECO | 89.756 | 1025 | 105 | 0 | 1 | 1025 | 1 | 1025 | 0 | 1823 | 100 | BAC0212\|mdtC/yegO\|sp\|P76399\|MDTC_ECO |
| 18791_chromosome | mdtG/yceE | *Phytobacter diazotrophicus* | Pd-PT2 | EJHDIJ_03933 | BAC0215\|mdtG/yceE\|sp\|P25744\|MDTG_ECO | 83.168 | 404 | 68 | 0 | 2 | 405 | 5 | 408 | 0 | 660 | 99 | BAC0215\|mdtG/yceE\|sp\|P25744\|MDTG_ECO |
| 18791_chromosome | mdtK/ydhE | *Phytobacter diazotrophicus* | Pd-PT2 | EJHDIJ_03537 | BAC0218\|mdtK/ydhE\|sp\|P37340\|MDTK_ECO | 89.059 | 457 | 50 | 0 | 1 | 457 | 1 | 457 | 0 | 813 | 100 | BAC0218\|mdtK/ydhE\|sp\|P37340\|MDTK_ECOL |
| 18791_chromosome | mgtA | *Phytobacter diazotrophicus* | Pd-PT2 | EJHDIJ_04771 | BAC0087\|mgtA\|sp\|P0ABB8\|ATMA_ECOLI | 85.128 | 901 | 131 | 1 | 1 | 901 | 1 | 898 | 0 | 1600 | 100 | BAC0087\|mgtA\|sp\|P0ABB8\|ATMA_ECOLI |
| 18791_chromosome | mntH/yfeP | *Phytobacter diazotrophicus* | Pd-PT2 | EJHDIJ_01008 | BAC0251\|mntH/yfeP\|sp\|P0A769\|MNTH_ECO | 90.291 | 412 | 40 | 0 | 1 | 412 | 1 | 412 | 0 | 731 | 100 | BAC0251\|mntH/yfeP\|sp\|P0A769\|MNTH_ECOL |
| 18791_chromosome | mntP/yebN | *Phytobacter diazotrophicus* | Pd-PT2 | EJHDIJ_00224 | BAC0252\|mntP/yebN\|sp\|P76264\|MNTP_ECO | 82.258 | 186 | 33 | 0 | 1 | 186 | 1 | 186 | 8.51e-113 | 315 | 99 | BAC0252\|mntP/yebN\|sp\|P76264\|MNTP_ECO |
| 18791_chromosome | mntR | *Phytobacter diazotrophicus* | Pd-PT2 | EJHDIJ_05499 | BAC0253\|mntR\|sp\|P0A9F1\|MNTR_ECOLI | 89.542 | 153 | 15 | 1 | 1 | 152 | 1 | 153 | 6,73E-81 | 269 | 97 | BAC0253\|mntR\|sp\|P0A9F1\|MNTR_ECOLI |
| 18791_chromosome | modA | *Phytobacter diazotrophicus* | Pd-PT2 | EJHDIJ_05441 | BAC0609\|modA\|sp\|P37329\|MODA_ECOLI | 83.529 | 255 | 42 | 0 | 1 | 255 | 1 | 255 | 2,40E-144 | 441 | 99 | BAC0609\|modA\|sp\|P37329\|MODA_ECOLI |
| 18791_chromosome | modB | *Phytobacter diazotrophicus* | Pd-PT2 | EJHDIJ_05442 | BAC0610\|modB\|sp\|P0AF01\|MODB_ECOLI | 91.703 | 229 | 19 | 0 | 1 | 229 | 1 | 229 | 1.23e-140 | 388 | 100 | BAC0610\|modB\|sp\|P0AF01\|MODB_ECOLI |
| 18791_chromosome | modC | *Phytobacter diazotrophicus* | Pd-PT2 | EJHDIJ_05443 | BAC0611\|modC\|sp\|P09833\|MODC_ECOLI | 85.795 | 352 | 50 | 0 | 1 | 352 | 1 | 352 | 0 | 582 | 100 | BAC0611\|modC\|sp\|P09833\|MODC_ECOLI |
| 18791_chromosome | modE | *Phytobacter diazotrophicus* | Pd-PT2 | EJHDIJ_05438 | BAC0608\|modE\|sp\|P0A9G8\|MODE_ECOLI | 82.443 | 262 | 46 | 0 | 1 | 262 | 1 | 262 | 6.65e-142 | 394 | 100 | BAC0608\|modE\|sp\|P0A9G8\|MODE_ECOLI |
| 18791_chromosome | ncrA | *Phytobacter diazotrophicus* | Pd-PT2 | EJHDIJ_04240 | BAC0263\|ncrA\|tr\|Q06VT3\|Q06VT3_9BACT | 100 | 432 | 0 | 0 | 1 | 432 | 1 | 432 | 0 | 865 | 100 | BAC0263\|ncrA\|tr\|Q06VT3\|Q06VT3_9BACT |
| 18791_chromosome | ncrB | *Phytobacter diazotrophicus* | Pd-PT2 | EJHDIJ_04241 | BAC0264\|ncrB\|tr\|Q06VT2\|Q06VT2_9BACT | 100 | 89 | 0 | 0 | 1 | 89 | 1 | 89 | 1.15e-61 | 177 | 100 | BAC0264\|ncrB\|tr\|Q06VT2\|Q06VT2_9BACT |
| 18791_chromosome | ncrC | *Phytobacter diazotrophicus* | Pd-PT2 | EJHDIJ_04242 | BAC0265\|ncrC\|tr\|D5CKG5\|D5CKG5_ENTCC | 100 | 376 | 0 | 0 | 1 | 376 | 1 | 376 | 0 | 768 | 100 | BAC0265\|ncrC\|tr\|D5CKG5\|D5CKG5_ENTCC |
| 18791_chromosome | ncrY | *Phytobacter diazotrophicus* | Pd-PT2 | EJHDIJ_04243 | BAC0266\|ncrY\|tr\|Q06VT0\|Q06VT0_9BACT | 100 | 136 | 0 | 0 | 1 | 136 | 5 | 140 | 1,67E-85 | 282 | 100 | BAC0266\|ncrY\|tr\|Q06VT0\|Q06VT0_9BACT |
| 18791_chromosome | nfsA | *Phytobacter diazotrophicus* | Pd-PT2 | EJHDIJ_02704 | BAC0540\|nfsA\|sp\|P17117\|NFSA_ECOLI | 81.667 | 240 | 44 | 0 | 1 | 240 | 1 | 240 | 5,54E-129 | 397 | 100 | BAC0540\|nfsA\|sp\|P17117\|NFSA_ECOLI |
| 18791_chromosome | nikA | *Phytobacter diazotrophicus* | Pd-PT2 | EJHDIJ_05596 | BAC0270\|nikA\|sp\|P33590\|NIKA_ECOLI | 80.88 | 523 | 100 | 0 | 1 | 523 | 2 | 524 | 0 | 899 | 100 | BAC0270\|nikA\|sp\|P33590\|NIKA_ECOLI |
| 18791_chromosome | nikB | *Phytobacter diazotrophicus* | Pd-PT2 | EJHDIJ_05595 | BAC0271\|nikB\|sp\|P33591\|NIKB_ECOLI | 84.395 | 314 | 49 | 0 | 1 | 314 | 1 | 314 | 0 | 549 | 100 | BAC0271\|nikB\|sp\|P33591\|NIKB_ECOLI |
| 18791_chromosome | nikC | *Phytobacter diazotrophicus* | Pd-PT2 | EJHDIJ_05594 | BAC0272\|nikC\|sp\|P0AFA9\|NIKC_ECOLI | 84.477 | 277 | 43 | 0 | 1 | 277 | 1 | 277 | 5.59e-163 | 449 | 100 | BAC0272\|nikC\|sp\|P0AFA9\|NIKC_ECOLI |
| 18791_chromosome | nikR | *Phytobacter diazotrophicus* | Pd-PT2 | EJHDIJ_05591 | BAC0275\|nikR\|sp\|P0A6Z6\|NIKR_ECOLI | 82.576 | 132 | 23 | 0 | 1 | 132 | 1 | 132 | 1.74e-68 | 199 | 89 | BAC0275\|nikR\|sp\|P0A6Z6\|NIKR_ECOLI |
| 18791_chromosome | oqxA | *Phytobacter diazotrophicus* | Pd-PT2 | EJHDIJ_02503 | BAC0294\|oqxA\|tr\|Q69HW3\|Q69HW3_ECOL | 90.537 | 391 | 37 | 0 | 1 | 391 | 1 | 391 | 0 | 683 | 100 | BAC0294\|oqxA\|tr\|Q69HW3\|Q69HW3_ECOLX |
| 18791_chromosome | oqxB | *Phytobacter diazotrophicus* | Pd-PT2 | EJHDIJ_02502 | BAC0295\|oqxB\|tr\|Q69HW2\|Q69HW2_ECOL | 96.952 | 1050 | 32 | 0 | 1 | 1050 | 1 | 1050 | 0 | 2056 | 100 | BAC0295\|oqxB\|tr\|Q69HW2\|Q69HW2_ECOLX |
| 18791_chromosome | ostA/lptD | *Phytobacter diazotrophicus* | Pd-PT2 | EJHDIJ_05288 | BAC0296\|ostA/lptD\|sp\|P31554\|LPTD_ECOLI | 81.783 | 785 | 138 | 4 | 9 | 789 | 1 | 784 | 0 | 1358 | 99 | BAC0296\|ostA/lptD\|sp\|P31554\|LPTD_ECOLI |
| 18791_chromosome | oxyRkp | *Phytobacter diazotrophicus* | Pd-PT2 | EJHDIJ_04753 | BAC0536\|oxyRkp\|tr\|C4WZN6\|C4WZN6_KLE | 97.705 | 305 | 7 | 0 | 1 | 305 | 1 | 305 | 0 | 611 | 100 | BAC0536\|oxyRkp\|tr\|C4WZN6\|C4WZN6_KLEP |
| 18791_chromosome | pcoA | *Phytobacter diazotrophicus* | Pd-PT2 | EJHDIJ_00386 | BAC0303\|pcoA\|sp\|Q47452\|PCOA_ECOLX | 100 | 605 | 0 | 0 | 1 | 605 | 1 | 605 | 0 | 1255 | 100 | BAC0303\|pcoA\|sp\|Q47452\|PCOA_ECOLX |
| 18791_chromosome | pcoB | *Phytobacter diazotrophicus* | Pd-PT2 | EJHDIJ_00387 | BAC0304\|pcoB\|sp\|Q47453\|PCOB_ECOLX | 99.662 | 296 | 1 | 0 | 3 | 298 | 1 | 296 | 0 | 605 | 99 | BAC0304\|pcoB\|sp\|Q47453\|PCOB_ECOLX |
| 18791_chromosome | pcoC | *Phytobacter diazotrophicus* | Pd-PT2 | EJHDIJ_00388 | BAC0305\|pcoC\|sp\|Q47454\|PCOC_ECOLX | 100 | 126 | 0 | 0 | 1 | 126 | 1 | 126 | 1,04E-75 | 256 | 100 | BAC0305\|pcoC\|sp\|Q47454\|PCOC_ECOLX |
| 18791_chromosome | pcoD | *Phytobacter diazotrophicus* | Pd-PT2 | EJHDIJ_00389 | BAC0306\|pcoD\|sp\|Q47455\|PCOD_ECOLX | 100 | 309 | 0 | 0 | 1 | 309 | 1 | 309 | 0 | 612 | 100 | BAC0306\|pcoD\|sp\|Q47455\|PCOD_ECOLX |
| 18791_chromosome | pcoE | *Phytobacter diazotrophicus* | Pd-PT2 | EJHDIJ_00392 | BAC0307\|pcoE\|sp\|Q47459\|PCOE_ECOLX | 90.972 | 144 | 13 | 0 | 1 | 144 | 1 | 144 | 1.94e-83 | 237 | 100 | BAC0307\|pcoE\|sp\|Q47459\|PCOE_ECOLX |
| 18791_chromosome | pcoR | *Phytobacter diazotrophicus* | Pd-PT2 | EJHDIJ_00390 | BAC0308\|pcoR\|sp\|Q47456\|PCOR_ECOLX | 100 | 226 | 0 | 0 | 1 | 226 | 1 | 226 | 6,75E-153 | 457 | 100 | BAC0308\|pcoR\|sp\|Q47456\|PCOR_ECOLX |
| 18791_chromosome | pcoS | *Phytobacter diazotrophicus* | Pd-PT2 | EJHDIJ_00391 | BAC0309\|pcoS\|sp\|Q47457\|PCOS_ECOLX | 98.712 | 466 | 6 | 0 | 1 | 466 | 1 | 466 | 0 | 945 | 100 | BAC0309\|pcoS\|sp\|Q47457\|PCOS_ECOLX |
| 18791_chromosome | phoB | *Phytobacter diazotrophicus* | Pd-PT2 | EJHDIJ_03854 | BAC0530\|phoB\|tr\|C4X6T6\|C4X6T6_KLEPN | 90.991 | 222 | 20 | 0 | 1 | 222 | 15 | 236 | 3,26E-136 | 417 | 99 | BAC0530\|phoB\|tr\|C4X6T6\|C4X6T6_KLEPN |
| 18791_chromosome | phoR | *Phytobacter diazotrophicus* | Pd-PT2 | EJHDIJ_03855 | BAC0531\|phoR\|tr\|C4X6T5\|C4X6T5_KLEPN | 81.59 | 478 | 87 | 1 | 1 | 477 | 5 | 482 | 0 | 827 | 99 | BAC0531\|phoR\|tr\|C4X6T5\|C4X6T5_KLEPN |
| 18791_chromosome | pitA | *Phytobacter diazotrophicus* | Pd-PT2 | EJHDIJ_02788 | BAC0312\|pitA\|sp\|P0AFJ7\|PITA_ECOLI | 85.972 | 499 | 69 | 1 | 1 | 498 | 1 | 499 | 0 | 846 | 100 | BAC0312\|pitA\|sp\|P0AFJ7\|PITA_ECOLI |
| 18791_chromosome | pstA | *Phytobacter diazotrophicus* | Pd-PT2 | EJHDIJ_04431 | BAC0315\|pstA\|sp\|P07654\|PSTA_ECOLI | 91.525 | 295 | 25 | 0 | 1 | 295 | 1 | 295 | 0 | 544 | 100 | BAC0315\|pstA\|sp\|P07654\|PSTA_ECOLI |
| 18791_chromosome | pstB | *Phytobacter diazotrophicus* | Pd-PT2 | EJHDIJ_04432 | BAC0316\|pstB\|sp\|P0AAH0\|PSTB_ECOLI | 97.276 | 257 | 7 | 0 | 1 | 257 | 1 | 257 | 0 | 526 | 100 | BAC0316\|pstB\|sp\|P0AAH0\|PSTB_ECOLI |
| 18791_chromosome | pstC | *Phytobacter diazotrophicus* | Pd-PT2 | EJHDIJ_04430 | BAC0317\|pstC\|sp\|P0AGH8\|PSTC_ECOLI | 94.984 | 319 | 16 | 0 | 1 | 319 | 1 | 319 | 0 | 594 | 100 | BAC0317\|pstC\|sp\|P0AGH8\|PSTC_ECOLI |
| 18791_chromosome | pstS | *Phytobacter diazotrophicus* | Pd-PT2 | EJHDIJ_04429 | BAC0318\|pstS\|sp\|P0AG82\|PSTS_ECOLI | 87.861 | 346 | 42 | 0 | 1 | 346 | 1 | 346 | 0 | 602 | 100 | BAC0318\|pstS\|sp\|P0AG82\|PSTS_ECOLI |
| 18791_chromosome | rcnR/yohL | *Phytobacter diazotrophicus* | Pd-PT2 | EJHDIJ_04579 | BAC0332\|rcnR/yohL\|sp\|P64530\|RCNR_ECO | 87.778 | 90 | 11 | 0 | 1 | 90 | 1 | 90 | 2,23E-39 | 161 | 100 | BAC0332\|rcnR/yohL\|sp\|P64530\|RCNR_ECOL |
| 18791_chromosome | robA | *Phytobacter diazotrophicus* | Pd-PT2 | EJHDIJ_00927 | BAC0334\|robA\|sp\|P0ACI0\|ROB_ECOLI | 81.661 | 289 | 53 | 0 | 1 | 289 | 1 | 289 | 0 | 496 | 100 | BAC0334\|robA\|sp\|P0ACI0\|ROB_ECOLI |
| 18791_chromosome | rpoS | *Phytobacter diazotrophicus* | Pd-PT2 | EJHDIJ_02847 | BAC0335\|rpoS\|sp\|P35540\|RPOS_SHIFL | 98.788 | 330 | 4 | 0 | 1 | 330 | 1 | 330 | 0 | 652 | 100 | BAC0335\|rpoS\|sp\|P35540\|RPOS_SHIFL |
| 18791_chromosome | silA | *Phytobacter diazotrophicus* | Pd-PT2 | EJHDIJ_00379 | BAC0341\|silA\|sp\|Q9ZHC9\|SILA_SALTM | 99.237 | 1048 | 8 | 0 | 1 | 1048 | 1 | 1048 | 0 | 2106 | 100 | BAC0341\|silA\|sp\|Q9ZHC9\|SILA_SALTM |
| 18791_chromosome | silB | *Phytobacter diazotrophicus* | Pd-PT2 | EJHDIJ_00378 | BAC0342\|silB\|sp\|Q9ZHD0\|SILB_SALTM | 96.977 | 430 | 13 | 0 | 1 | 430 | 1 | 430 | 0 | 862 | 100 | BAC0342\|silB\|sp\|Q9ZHD0\|SILB_SALTM |
| 18791_chromosome | silC | *Phytobacter diazotrophicus* | Pd-PT2 | EJHDIJ_00376 | BAC0343\|silC\|sp\|Q9ZHD2\|SILC_SALTM | 99.349 | 461 | 3 | 0 | 1 | 461 | 1 | 461 | 0 | 931 | 100 | BAC0343\|silC\|sp\|Q9ZHD2\|SILC_SALTM |
| 18791_chromosome | silE | *Phytobacter diazotrophicus* | Pd-PT2 | EJHDIJ_00373 | BAC0344\|silE\|sp\|Q9Z4N3\|SILE_SALTM | 92.308 | 143 | 11 | 0 | 1 | 143 | 1 | 143 | 6,07E-81 | 268 | 100 | BAC0344\|silE\|sp\|Q9Z4N3\|SILE_SALTM |
| 18791_chromosome | silF | *Phytobacter diazotrophicus* | Pd-PT2 | EJHDIJ_00377 | tr\|R4WBT7\|R4WBT7_KLEPN | 99.145 | 117 | 1 | 0 | 1 | 117 | 1 | 117 | 1.41e-84 | 237 | 100 | tr\|R4WBT7\|R4WBT7_KLEPN |
| 18791_chromosome | silP | *Phytobacter diazotrophicus* | Pd-PT2 | EJHDIJ_00381 | BAC0346\|silP\|sp\|Q9ZHC7\|SILP_SALTM | 96.324 | 816 | 27 | 2 | 1 | 815 | 11 | 824 | 0 | 1590 | 100 | BAC0346\|silP\|sp\|Q9ZHC7\|SILP_SALTM |
| 18791_chromosome | silR | *Phytobacter diazotrophicus* | Pd-PT2 | EJHDIJ_00375 | BAC0347\|silR\|sp\|Q9ZHD3\|SILR_SALTM | 95.175 | 228 | 9 | 2 | 1 | 226 | 1 | 228 | 1,20E-138 | 424 | 100 | BAC0347\|silR\|sp\|Q9ZHD3\|SILR_SALTM |
| 18791_chromosome | silS | *Phytobacter diazotrophicus* | Pd-PT2 | EJHDIJ_00374 | BAC0348\|silS\|sp\|Q9ZHD4\|SILS_SALTM | 93.737 | 495 | 27 | 3 | 1 | 491 | 1 | 495 | 0 | 932 | 100 | BAC0348\|silS\|sp\|Q9ZHD4\|SILS_SALTM |
| 18791_chromosome | smdA | *Phytobacter diazotrophicus* | Pd-PT2 | EJHDIJ_04096 | BAC0353\|smdA\|tr\|A7VN01\|A7VN01_SERMA | 81.261 | 587 | 110 | 0 | 1 | 587 | 1 | 587 | 0 | 951 | 100 | BAC0353\|smdA\|tr\|A7VN01\|A7VN01_SERMA |
| 18791_chromosome | sodA | *Phytobacter diazotrophicus* | Pd-PT2 | EJHDIJ_04695 | BAC0368\|sodA\|sp\|P00448\|SODM_ECOLI | 97.087 | 206 | 6 | 0 | 1 | 206 | 1 | 206 | 1,32E-136 | 417 | 100 | BAC0368\|sodA\|sp\|P00448\|SODM_ECOLI |
| 18791_chromosome | sodB | *Phytobacter diazotrophicus* | Pd-PT2 | EJHDIJ_03548 | BAC0707\|sodB\|sp\|P0AGD3\|SODF_ECOLI | 90.674 | 193 | 18 | 0 | 1 | 193 | 1 | 193 | 2,05E-117 | 367 | 100 | BAC0707\|sodB\|sp\|P0AGD3\|SODF_ECOLI |
| 18791_chromosome | soxR | *Phytobacter diazotrophicus* | Pd-PT2 | EJHDIJ_05061 | BAC0370\|soxR\|sp\|P0ACS2\|SOXR_ECOLI | 88.816 | 152 | 17 | 0 | 1 | 152 | 1 | 152 | 7,89E-86 | 281 | 100 | BAC0370\|soxR\|sp\|P0ACS2\|SOXR_ECOLI |
| 18791_chromosome | soxS | *Phytobacter diazotrophicus* | Pd-PT2 | EJHDIJ_05060 | BAC0371\|soxS\|sp\|P0A9E2\|SOXS_ECOLI | 90.476 | 105 | 10 | 0 | 1 | 105 | 1 | 105 | 3.8e-69 | 197 | 98 | BAC0371\|soxS\|sp\|P0A9E2\|SOXS_ECOLI |
| 18791_chromosome | sugE | *Phytobacter diazotrophicus* | Pd-PT2 | EJHDIJ_05621 | BAC0378\|sugE\|sp\|P69937\|SUGE_ECOLI | 87.5 | 104 | 13 | 0 | 1 | 104 | 1 | 104 | 3.32e-59 | 172 | 99 | BAC0378\|sugE\|sp\|P69937\|SUGE_ECOLI |
| 18791_chromosome | tolC | *Phytobacter diazotrophicus* | Pd-PT2 | EJHDIJ_03310 | BAC0393\|tolC\|sp\|P02930\|TOLC_ECOLI | 86.57 | 484 | 61 | 2 | 1 | 480 | 1 | 484 | 0 | 823 | 99 | BAC0393\|tolC\|sp\|P02930\|TOLC_ECOLI |
| 18791_chromosome | ychH | *Phytobacter diazotrophicus* | Pd-PT2 | EJHDIJ_00094 | BAC0434\|ychH\|sp\|P0AB49\|YCHH_ECOLI | 86.957 | 92 | 11 | 1 | 1 | 91 | 1 | 92 | 1,89E-30 | 139 | 100 | BAC0434\|ychH\|sp\|P0AB49\|YCHH_ECOLI |
| 18791_chromosome | yieF | *Phytobacter diazotrophicus* | Pd-PT2 | EJHDIJ_04439 | BAC0541\|yieF\|sp\|P0AGE6\|YIEF_ECOLI | 86.631 | 187 | 25 | 0 | 1 | 187 | 1 | 187 | 2.62e-122 | 338 | 99 | BAC0541\|yieF\|sp\|P0AGE6\|YIEF_ECOLI |
| 18791_chromosome | zntR/yhdM | *Phytobacter diazotrophicus* | Pd-PT2 | EJHDIJ_00446 | BAC0462\|zntR/yhdM\|sp\|P0ACS5\|ZNTR_ECO | 86.861 | 137 | 18 | 0 | 1 | 137 | 1 | 137 | 9.85e-90 | 252 | 99 | BAC0462\|zntR/yhdM\|sp\|P0ACS5\|ZNTR_ECO |
| 18791_chromosome | znuB/yebI | *Phytobacter diazotrophicus* | Pd-PT2 | EJHDIJ_01138 | BAC0464\|znuB/yebI\|sp\|P39832\|ZNUB_ECOL | 93.487 | 261 | 17 | 0 | 1 | 261 | 1 | 261 | 2,13E-159 | 479 | 100 | BAC0464\|znuB/yebI\|sp\|P39832\|ZNUB_ECOLI |
| 18791_chromosome | znuC/yebM | *Phytobacter diazotrophicus* | Pd-PT2 | EJHDIJ_01139 | BAC0465\|znuC/yebM\|sp\|P0A9X1\|ZNUC_EC | 88.4 | 250 | 29 | 0 | 1 | 250 | 1 | 250 | 5,21E-150 | 452 | 99 | BAC0465\|znuC/yebM\|sp\|P0A9X1\|ZNUC_ECO |
| 18791_chromosome | zraR/hydH | *Phytobacter diazotrophicus* | Pd-PT2 | EJHDIJ_02291 | BAC0467\|zraR/hydH\|sp\|P14375\|ZRAR_ECO | 83.521 | 443 | 71 | 1 | 1 | 443 | 1 | 441 | 0 | 746 | 100 | BAC0467\|zraR/hydH\|sp\|P14375\|ZRAR_ECOL |
| 18791_chromosome | zraR/hydH | *Phytobacter diazotrophicus* | Pd-PT2 | EJHDIJ_02899 | BAC0467\|zraR/hydH\|sp\|P14375\|ZRAR_ECO | 87.5 | 8 | 1 | 0 | 6 | 13 | 320 | 327 | 6 | 18.1 | 93 | BAC0467\|zraR/hydH\|sp\|P14375\|ZRAR_ECOL |
| 18791_chromosome | zupT/ygiE | *Phytobacter diazotrophicus* | Pd-PT2 | EJHDIJ_03306 | BAC0469\|zupT/ygiE\|sp\|P0A8H3\|ZUPT_ECO | 88.803 | 259 | 27 | 1 | 1 | 259 | 1 | 257 | 9,00E-142 | 431 | 100 | BAC0469\|zupT/ygiE\|sp\|P0A8H3\|ZUPT_ECOL |
| 18791_chromosome | zur/yjbK | *Phytobacter diazotrophicus* | Pd-PT2 | EJHDIJ_05041 | BAC0470\|zur/yjbK\|sp\|P0AC51\|ZUR_ECOLI | 88.304 | 171 | 20 | 0 | 1 | 171 | 1 | 171 | 2.17e-114 | 317 | 100 | BAC0470\|zur/yjbK\|sp\|P0AC51\|ZUR_ECOLI |
| 18794_chromosome | acrA | *Phytobacter diazotrophicus* | Pd-PT2 | KIHHPO_04655 | BAC0005\|acrA\|sp\|P0AE06\|ACRA_ECOLI | 84.171 | 398 | 62 | 1 | 1 | 398 | 1 | 397 | 0 | 642 | 100 | BAC0005\|acrA\|sp\|P0AE06\|ACRA_ECOLI |
| 18794_chromosome | acrB | *Phytobacter diazotrophicus* | Pd-PT2 | KIHHPO_04656 | BAC0006\|acrB\|sp\|P31224\|ACRB_ECOLI | 89.323 | 1049 | 112 | 0 | 1 | 1049 | 1 | 1049 | 0 | 1909 | 100 | BAC0006\|acrB\|sp\|P31224\|ACRB_ECOLI |

| | | | | | | | | | | | | | | | | | |
|---|---|---|---|---|---|---|---|---|---|---|---|---|---|---|---|---|---|
| 18794_chromosome | acrD | *Phytobacter diazotrophicus* | Pd-PT2 | KIHHPO_01517 | BAC0563\|acrD\|tr\|Q8ZN77\|Q8ZN77_SALTY | 90.821 | 1035 | 95 | 0 | 1 | 1035 | 1 | 1035 | 0 | 1950 | 99 | BAC0563\|acrD\|tr\|Q8ZN77\|Q8ZN77_SALTY |
| 18794_chromosome | actP/yjcG | *Phytobacter diazotrophicus* | Pd-PT2 | KIHHPO_05520 | BAC0564\|actP/yjcG\|sp\|P32705\|ACTP_ECOL | 90.893 | 549 | 50 | 0 | 1 | 549 | 1 | 549 | 0 | 1010 | 100 | BAC0564\|actP/yjcG\|sp\|P32705\|ACTP_ECOLI |
| 18794_chromosome | arsB | *Phytobacter diazotrophicus* | Pd-PT2 | KIHHPO_03704 | BAC0577\|arsB\|sp\|P74985\|ARSB_YEREN | 90.676 | 429 | 40 | 0 | 1 | 429 | 1 | 429 | 0 | 767 | 100 | BAC0577\|arsB\|sp\|P74985\|ARSB_YEREN |
| 18794_chromosome | arsC | *Phytobacter diazotrophicus* | Pd-PT2 | KIHHPO_02684 | BAC0584\|arsC\|sp\|O50595\|ARSC_ACIMA | 92.199 | 141 | 11 | 0 | 1 | 141 | 1 | 141 | 1,37E-79 | 267 | 100 | BAC0584\|arsC\|sp\|O50595\|ARSC_ACIMA |
| 18794_chromosome | arsC | *Phytobacter diazotrophicus* | Pd-PT2 | KIHHPO_03703 | BAC0584\|arsC\|sp\|O50595\|ARSC_ACIMA | 83.688 | 141 | 23 | 0 | 1 | 141 | 1 | 141 | 8.91e-92 | 258 | 100 | BAC0584\|arsC\|sp\|O50595\|ARSC_ACIMA |
| 18794_chromosome | arsH | *Phytobacter diazotrophicus* | Pd-PT2 | KIHHPO_03706 | BAC0034\|arsH\|tr\|E8PS81\|E8PS81_YERPE | 91.81 | 232 | 19 | 0 | 1 | 232 | 1 | 232 | 2.06e-164 | 449 | 100 | BAC0034\|arsH\|tr\|E8PS81\|E8PS81_YERPE |
| 18794_chromosome | arsR | *Phytobacter diazotrophicus* | Pd-PT2 | KIHHPO_03705 | BAC0588\|arsR\|tr\|P74986\|P74986_YEREN | 82.178 | 101 | 17 | 1 | 1 | 100 | 1 | 101 | 6.64e-59 | 172 | 94 | BAC0588\|arsR\|tr\|P74986\|P74986_YEREN |
| 18794_chromosome | baeR | *Phytobacter diazotrophicus* | Pd-PT2 | KIHHPO_01843 | BAC0039\|baeR\|sp\|P69228\|BAER_ECOLI | 93.333 | 240 | 16 | 0 | 1 | 240 | 1 | 240 | 2,21E-152 | 459 | 100 | BAC0039\|baeR\|sp\|P69228\|BAER_ECOLI |
| 18794_chromosome | bcr | *Phytobacter diazotrophicus* | Pd-PT2 | KIHHPO_01755 | BAC0041\|bcr\|sp\|P28246\|BCR_ECOLI | 85.859 | 396 | 56 | 0 | 1 | 396 | 1 | 396 | 0 | 661 | 99 | BAC0041\|bcr\|sp\|P28246\|BCR_ECOLI |
| 18794_chromosome | bhsA/ycfR/com | *Phytobacter diazotrophicus* | Pd-PT2 | KIHHPO_02270 | BAC0049\|bhsA/ycfR/comC\|sp\|P0AB40\|BHSA | 80 | 85 | 17 | 0 | 1 | 85 | 1 | 85 | 3,83E-31 | 140 | 100 | BAC0049\|bhsA/ycfR/comC\|sp\|P0AB40\|BHSA_ |
| 18794_chromosome | chrA | *Phytobacter diazotrophicus* | Pd-PT2 | KIHHPO_02985 | tr\|A0ABN6LZT4\|A0ABN6LZT4_9ENTR | 100 | 459 | 0 | 0 | 1 | 459 | 1 | 459 | 0 | 901 | 100 | tr\|A0ABN6LZT4\|A0ABN6LZT4_9ENTR |
| 18794_chromosome | chrB | *Phytobacter diazotrophicus* | Pd-PT2 | KIHHPO_02984 | tr\|A0ABN6LZX9\|A0ABN6LZX9_9ENTR | 100 | 325 | 0 | 0 | 1 | 325 | 1 | 325 | 0 | 665 | 100 | tr\|A0ABN6LZX9\|A0ABN6LZX9_9ENTR |
| 18794_chromosome | copA | *Phytobacter diazotrophicus* | Pd-PT2 | KIHHPO_04634 | BAC0725\|copA\|sp\|Q59385\|COPA_ECOLI | 84.772 | 834 | 126 | 1 | 1 | 833 | 1 | 834 | 0 | 1390 | 100 | BAC0725\|copA\|sp\|Q59385\|COPA_ECOLI |
| 18794_chromosome | corA | *Phytobacter diazotrophicus* | Pd-PT2 | KIHHPO_05691 | BAC0641\|corA\|sp\|P0A2R8\|CORA_SALTY | 95.253 | 316 | 15 | 0 | 1 | 316 | 1 | 316 | 0 | 616 | 100 | BAC0641\|corA\|sp\|P0A2R8\|CORA_SALTY |
| 18794_chromosome | corC | *Phytobacter diazotrophicus* | Pd-PT2 | KIHHPO_04364 | BAC0088\|corC\|sp\|P0A2L3\|CORC_SALTY | 93.493 | 292 | 18 | 1 | 1 | 291 | 1 | 292 | 0 | 526 | 100 | BAC0088\|corC\|sp\|P0A2L3\|CORC_SALTY |
| 18794_chromosome | corD | *Phytobacter diazotrophicus* | Pd-PT2 | KIHHPO_05120 | BAC0644\|corD\|sp\|Q56017\|APAG_SALTY | 85.6 | 125 | 18 | 0 | 1 | 125 | 1 | 125 | 1,25E-61 | 221 | 100 | BAC0644\|corD\|sp\|Q56017\|APAG_SALTY |
| 18794_chromosome | cpxA | *Phytobacter diazotrophicus* | Pd-PT2 | KIHHPO_05814 | BAC0532\|cpxA\|tr\|C4WZK5\|C4WZK5_KLEPN | 94.53 | 457 | 25 | 0 | 1 | 457 | 1 | 457 | 0 | 822 | 100 | BAC0532\|cpxA\|tr\|C4WZK5\|C4WZK5_KLEPN |
| 18794_chromosome | cpxR | *Phytobacter diazotrophicus* | Pd-PT2 | KIHHPO_05813 | BAC0533\|cpxR\|tr\|C4WZK6\|C4WZK6_KLEPN | 96.121 | 232 | 9 | 0 | 1 | 232 | 1 | 232 | 4.62e-155 | 425 | 100 | BAC0533\|cpxR\|tr\|C4WZK6\|C4WZK6_KLEPN |
| 18794_chromosome | cueR/ybbI | *Phytobacter diazotrophicus* | Pd-PT2 | KIHHPO_04633 | BAC0105\|cueR/ybbI\|sp\|P0A9G4\|CUER_EC | 84.328 | 134 | 21 | 0 | 1 | 134 | 1 | 134 | 2.51e-86 | 243 | 97 | BAC0105\|cueR/ybbI\|sp\|P0A9G4\|CUER_ECO |
| 18794_chromosome | cutA | *Phytobacter diazotrophicus* | Pd-PT2 | KIHHPO_05487 | BAC0113\|cutA\|sp\|P69488\|CUTA_ECOLI | 80.392 | 102 | 20 | 0 | 6 | 107 | 11 | 112 | 8.94e-61 | 177 | 95 | BAC0113\|cutA\|sp\|P69488\|CUTA_ECOLI |
| 18794_chromosome | cutE/lnt | *Phytobacter diazotrophicus* | Pd-PT2 | KIHHPO_04365 | BAC0115\|cutE/lnt\|sp\|P23930\|LNT_ECOLI | 83.203 | 512 | 86 | 0 | 1 | 512 | 1 | 512 | 0 | 880 | 100 | BAC0115\|cutE/lnt\|sp\|P23930\|LNT_ECOLI |
| 18794_chromosome | dsbA | *Phytobacter diazotrophicus* | Pd-PT2 | KIHHPO_05875 | BAC0136\|dsbA\|sp\|P0AEG4\|DSBA_ECOLI | 80.769 | 208 | 39 | 1 | 1 | 207 | 1 | 208 | 3,51E-114 | 360 | 100 | BAC0136\|dsbA\|sp\|P0AEG4\|DSBA_ECOLI |
| 18794_chromosome | dsbB | *Phytobacter diazotrophicus* | Pd-PT2 | KIHHPO_03581 | BAC0137\|dsbB\|sp\|P0A6M2\|DSBB_ECOLI | 82.955 | 176 | 30 | 0 | 1 | 176 | 1 | 176 | 1.18e-112 | 313 | 100 | BAC0137\|dsbB\|sp\|P0A6M2\|DSBB_ECOLI |
| 18794_chromosome | dsbC | *Phytobacter diazotrophicus* | Pd-PT2 | KIHHPO_01036 | BAC0138\|dsbC\|sp\|P0AEG6\|DSBC_ECOLI | 82.278 | 237 | 41 | 1 | 1 | 237 | 1 | 236 | 1.87e-149 | 411 | 100 | BAC0138\|dsbC\|sp\|P0AEG6\|DSBC_ECOLI |
| 18794_chromosome | emmdR | *Phytobacter diazotrophicus* | Pd-PT2 | KIHHPO_02029 | BAC0146\|emmdR\|tr\|D5CJ69\|D5CJ69_ENTC | 89.542 | 459 | 48 | 0 | 1 | 459 | 1 | 459 | 0 | 825 | 99 | BAC0146\|emmdR\|tr\|D5CJ69\|D5CJ69_ENTCC |
| 18794_chromosome | emrA | *Phytobacter diazotrophicus* | Pd-PT2 | KIHHPO_01278 | BAC0147\|emrA\|sp\|P27303\|EMRA_ECOLI | 83.077 | 390 | 66 | 0 | 1 | 390 | 1 | 390 | 0 | 659 | 100 | BAC0147\|emrA\|sp\|P27303\|EMRA_ECOLI |
| 18794_chromosome | emrB | *Phytobacter diazotrophicus* | Pd-PT2 | KIHHPO_01277 | BAC0148\|emrB\|sp\|P0AEJ0\|EMRB_ECOLI | 94.024 | 502 | 30 | 0 | 1 | 502 | 1 | 502 | 0 | 939 | 98 | BAC0148\|emrB\|sp\|P0AEJ0\|EMRB_ECOLI |
| 18794_chromosome | emrD | *Phytobacter diazotrophicus* | Pd-PT2 | KIHHPO_00027 | BAC0149\|emrD\|sp\|P31442\|EMRD_ECOLI | 82.564 | 390 | 68 | 0 | 1 | 390 | 1 | 390 | 0 | 567 | 94 | BAC0149\|emrD\|sp\|P31442\|EMRD_ECOLI |
| 18794_chromosome | emrR | *Phytobacter diazotrophicus* | Pd-PT2 | KIHHPO_01279 | BAC0559\|emrR\|sp\|P0ACR9\|MPRA_ECOLI | 91.429 | 175 | 15 | 0 | 1 | 175 | 1 | 175 | 1,52E-105 | 335 | 99 | BAC0559\|emrR\|sp\|P0ACR9\|MPRA_ECOLI |
| 18794_chromosome | fabI | *Phytobacter diazotrophicus* | Pd-PT2 | KIHHPO_03165 | BAC0156\|fabI\|sp\|P0AEK4\|FABI_ECOLI | 93.893 | 262 | 16 | 0 | 1 | 262 | 1 | 262 | 0 | 510 | 100 | BAC0156\|fabI\|sp\|P0AEK4\|FABI_ECOLI |
| 18794_chromosome | fieF/yiip | *Phytobacter diazotrophicus* | Pd-PT2 | KIHHPO_05811 | BAC0167\|fieF/yiip\|sp\|P69380\|FIEF_ECOLI | 88.356 | 292 | 34 | 0 | 1 | 292 | 1 | 292 | 0 | 516 | 99 | BAC0167\|fieF/yiip\|sp\|P69380\|FIEF_ECOLI |
| 18794_chromosome | glpF | *Phytobacter diazotrophicus* | Pd-PT2 | KIHHPO_05798 | BAC0181\|glpF\|sp\|P0AER0\|GLPF_ECOLI | 89.362 | 282 | 29 | 1 | 1 | 282 | 1 | 281 | 0 | 515 | 100 | BAC0181\|glpF\|sp\|P0AER0\|GLPF_ECOLI |
| 18794_chromosome | ibpA | *Phytobacter diazotrophicus* | Pd-PT2 | KIHHPO_00017 | BAC0194\|ibpA\|sp\|P0C054\|IBPA_ECOLI | 94.161 | 137 | 8 | 0 | 1 | 137 | 1 | 137 | 9,34E-80 | 265 | 100 | BAC0194\|ibpA\|sp\|P0C054\|IBPA_ECOLI |
| 18794_chromosome | ibpB | *Phytobacter diazotrophicus* | Pd-PT2 | KIHHPO_00018 | BAC0195\|ibpB\|sp\|P0C058\|IBPB_ECOLI | 80.986 | 142 | 27 | 0 | 1 | 142 | 1 | 142 | 2,54E-70 | 244 | 100 | BAC0195\|ibpB\|sp\|P0C058\|IBPB_ECOLI |
| 18794_chromosome | iclR | *Phytobacter diazotrophicus* | Pd-PT2 | KIHHPO_05592 | BAC0196\|iclR\|sp\|P16528\|ICLR_ECOLI | 87.591 | 274 | 34 | 0 | 1 | 274 | 1 | 274 | 0 | 497 | 99 | BAC0196\|iclR\|sp\|P16528\|ICLR_ECOLI |
| 18794_chromosome | kexD | *Phytobacter diazotrophicus* | Pd-PT2 | KIHHPO_02605 | BAC0492\|kexD\|tr\|A6TA71\|A6TA71_KLEP7 | 86.017 | 1037 | 145 | 0 | 1 | 1037 | 1 | 1037 | 0 | 1835 | 99 | BAC0492\|kexD\|tr\|A6TA71\|A6TA71_KLEP7 |
| 18794_chromosome | kpnE | *Phytobacter diazotrophicus* | Pd-PT2 | KIHHPO_02704 | BAC0476\|kpnE\|tr\|C4X7Z3\|C4X7Z3_KLEPN | 81.667 | 120 | 22 | 0 | 1 | 120 | 1 | 120 | 1.63e-65 | 189 | 100 | BAC0476\|kpnE\|tr\|C4X7Z3\|C4X7Z3_KLEPN |
| 18794_chromosome | kpnF | *Phytobacter diazotrophicus* | Pd-PT2 | KIHHPO_02705 | BAC0477\|kpnF\|tr\|C4X7Z4\|C4X7Z4_KLEPN | 83.486 | 109 | 18 | 0 | 1 | 109 | 1 | 109 | 6.4e-63 | 182 | 100 | BAC0477\|kpnF\|tr\|C4X7Z4\|C4X7Z4_KLEPN |
| 18794_chromosome | kpnO | *Phytobacter diazotrophicus* | Pd-PT2 | KIHHPO_01737 | BAC0529\|kpnO\|tr\|C4XBC3\|C4XBC3_KLEPN | 82.667 | 375 | 53 | 3 | 1 | 373 | 1 | 365 | 0 | 607 | 100 | BAC0529\|kpnO\|tr\|C4XBC3\|C4XBC3_KLEPN |
| 18794_chromosome | marA | *Phytobacter diazotrophicus* | Pd-PT2 | KIHHPO_02786 | BAC0560\|marA\|sp\|P0ACH5\|MARA_ECOLI | 92.126 | 127 | 10 | 0 | 1 | 127 | 1 | 127 | 2,63E-71 | 245 | 100 | BAC0560\|marA\|sp\|P0ACH5\|MARA_ECOLI |
| 18794_chromosome | marR | *Phytobacter diazotrophicus* | Pd-PT2 | KIHHPO_02787 | BAC0561\|marR\|sp\|P27245\|MARR_ECOLI | 87.5 | 144 | 18 | 0 | 11 | 154 | 1 | 144 | 5,68E-79 | 266 | 94 | BAC0561\|marR\|sp\|P27245\|MARR_ECOLI |
| 18794_chromosome | mdfA/cmr | *Phytobacter diazotrophicus* | Pd-PT2 | KIHHPO_04170 | BAC0208\|mdfA/cmr\|sp\|P0AEY8\|MDFA_ECO | 87.286 | 409 | 52 | 0 | 1 | 409 | 1 | 409 | 0 | 716 | 99 | BAC0208\|mdfA/cmr\|sp\|P0AEY8\|MDFA_ECOL |
| 18794_chromosome | mdtB/yegN | *Phytobacter diazotrophicus* | Pd-PT2 | KIHHPO_01847 | BAC0211\|mdtB/yegN\|sp\|P76398\|MDTB_EC | 90.288 | 1040 | 101 | 0 | 1 | 1040 | 1 | 1040 | 0 | 1839 | 100 | BAC0211\|mdtB/yegN\|sp\|P76398\|MDTB_ECO |
| 18794_chromosome | mdtC/yegO | *Phytobacter diazotrophicus* | Pd-PT2 | KIHHPO_01846 | BAC0212\|mdtC/yegO\|sp\|P76399\|MDTC_EC | 89.756 | 1025 | 105 | 0 | 1 | 1025 | 1 | 1025 | 0 | 1823 | 100 | BAC0212\|mdtC/yegO\|sp\|P76399\|MDTC_ECO |
| 18794_chromosome | mdtG/yceE | *Phytobacter diazotrophicus* | Pd-PT2 | KIHHPO_02209 | BAC0215\|mdtG/yceE\|sp\|P25744\|MDTG_EC | 83.168 | 404 | 68 | 0 | 2 | 405 | 5 | 408 | 0 | 660 | 99 | BAC0215\|mdtG/yceE\|sp\|P25744\|MDTG_ECO |
| 18794_chromosome | mdtK/ydhE | *Phytobacter diazotrophicus* | Pd-PT2 | KIHHPO_02505 | BAC0218\|mdtK/ydhE\|sp\|P37340\|MDTK_EC | 89.059 | 457 | 50 | 0 | 1 | 457 | 1 | 457 | 0 | 813 | 100 | BAC0218\|mdtK/ydhE\|sp\|P37340\|MDTK_ECO |
| 18794_chromosome | mgtA | *Phytobacter diazotrophicus* | Pd-PT2 | KIHHPO_05353 | BAC0087\|mgtA\|sp\|P0ABB8\|ATMA_ECOLI | 85.128 | 901 | 131 | 1 | 1 | 901 | 1 | 898 | 0 | 1600 | 100 | BAC0087\|mgtA\|sp\|P0ABB8\|ATMA_ECOLI |
| 18794_chromosome | mntH/yfeP | *Phytobacter diazotrophicus* | Pd-PT2 | KIHHPO_01558 | BAC0251\|mntH/yfeP\|sp\|P0A769\|MNTH_EC | 90.291 | 412 | 40 | 0 | 1 | 412 | 1 | 412 | 0 | 731 | 100 | BAC0251\|mntH/yfeP\|sp\|P0A769\|MNTH_ECO |
| 18794_chromosome | mntP/yebN | *Phytobacter diazotrophicus* | Pd-PT2 | KIHHPO_03680 | BAC0252\|mntP/yebN\|sp\|P76264\|MNTP_EC | 82.258 | 186 | 33 | 0 | 1 | 186 | 1 | 186 | 8.51e-113 | 315 | 99 | BAC0252\|mntP/yebN\|sp\|P76264\|MNTP_ECO |
| 18794_chromosome | mntR | *Phytobacter diazotrophicus* | Pd-PT2 | KIHHPO_04223 | BAC0253\|mntR\|sp\|P0A9F1\|MNTR_ECOLI | 89.542 | 153 | 15 | 1 | 1 | 152 | 1 | 153 | 6,73E-81 | 269 | 97 | BAC0253\|mntR\|sp\|P0A9F1\|MNTR_ECOLI |
| 18794_chromosome | modA | *Phytobacter diazotrophicus* | Pd-PT2 | KIHHPO_04281 | BAC0609\|modA\|sp\|P37329\|MODA_ECOLI | 83.529 | 255 | 42 | 0 | 1 | 255 | 1 | 255 | 2,40E-144 | 441 | 99 | BAC0609\|modA\|sp\|P37329\|MODA_ECOLI |
| 18794_chromosome | modB | *Phytobacter diazotrophicus* | Pd-PT2 | KIHHPO_04280 | BAC0610\|modB\|sp\|P0AF01\|MODB_ECOLI | 91.703 | 229 | 19 | 0 | 1 | 229 | 1 | 229 | 1.23e-140 | 388 | 100 | BAC0610\|modB\|sp\|P0AF01\|MODB_ECOLI |
| 18794_chromosome | modC | *Phytobacter diazotrophicus* | Pd-PT2 | KIHHPO_04279 | BAC0611\|modC\|sp\|P09833\|MODC_ECOLI | 85.795 | 352 | 50 | 0 | 1 | 352 | 1 | 352 | 0 | 582 | 100 | BAC0611\|modC\|sp\|P09833\|MODC_ECOLI |
| 18794_chromosome | modE | *Phytobacter diazotrophicus* | Pd-PT2 | KIHHPO_04284 | BAC0608\|modE\|sp\|P0A9G8\|MODE_ECOLI | 82.443 | 262 | 46 | 0 | 1 | 262 | 1 | 262 | 6.65e-142 | 394 | 100 | BAC0608\|modE\|sp\|P0A9G8\|MODE_ECOLI |
| 18794_chromosome | ncrA | *Phytobacter diazotrophicus* | Pd-PT2 | KIHHPO_02980 | BAC0263\|ncrA\|tr\|Q06VT3\|Q06VT3_9BACT | 100 | 432 | 0 | 0 | 1 | 432 | 1 | 432 | 0 | 865 | 100 | BAC0263\|ncrA\|tr\|Q06VT3\|Q06VT3_9BACT |
| 18794_chromosome | ncrB | *Phytobacter diazotrophicus* | Pd-PT2 | KIHHPO_02979 | BAC0264\|ncrB\|tr\|Q06VT2\|Q06VT2_9BACT | 100 | 89 | 0 | 0 | 1 | 89 | 1 | 89 | 1.15e-61 | 177 | 100 | BAC0264\|ncrB\|tr\|Q06VT2\|Q06VT2_9BACT |
| 18794_chromosome | ncrC | *Phytobacter diazotrophicus* | Pd-PT2 | KIHHPO_02978 | BAC0265\|ncrC\|tr\|D5CKG5\|D5CKG5_ENTCC | 100 | 376 | 0 | 0 | 1 | 376 | 1 | 376 | 0 | 768 | 100 | BAC0265\|ncrC\|tr\|D5CKG5\|D5CKG5_ENTCC |
| 18794_chromosome | ncrY | *Phytobacter diazotrophicus* | Pd-PT2 | KIHHPO_02977 | BAC0266\|ncrY\|tr\|Q06VT0\|Q06VT0_9BACT | 100 | 136 | 0 | 0 | 1 | 136 | 5 | 140 | 1,67E-85 | 282 | 100 | BAC0266\|ncrY\|tr\|Q06VT0\|Q06VT0_9BACT |
| 18794_chromosome | nfsA | *Phytobacter diazotrophicus* | Pd-PT2 | KIHHPO_04155 | BAC0540\|nfsA\|sp\|P17117\|NFSA_ECOLI | 81.667 | 240 | 44 | 0 | 1 | 240 | 1 | 240 | 5,54E-129 | 397 | 100 | BAC0540\|nfsA\|sp\|P17117\|NFSA_ECOLI |
| 18794_chromosome | nikA | *Phytobacter diazotrophicus* | Pd-PT2 | KIHHPO_00314 | BAC0270\|nikA\|sp\|P33590\|NIKA_ECOLI | 80.88 | 523 | 100 | 0 | 1 | 523 | 2 | 524 | 0 | 899 | 100 | BAC0270\|nikA\|sp\|P33590\|NIKA_ECOLI |
| 18794_chromosome | nikB | *Phytobacter diazotrophicus* | Pd-PT2 | KIHHPO_00313 | BAC0271\|nikB\|sp\|P33591\|NIKB_ECOLI | 84.395 | 314 | 49 | 0 | 1 | 314 | 1 | 314 | 0 | 549 | 100 | BAC0271\|nikB\|sp\|P33591\|NIKB_ECOLI |
| 18794_chromosome | nikC | *Phytobacter diazotrophicus* | Pd-PT2 | KIHHPO_00312 | BAC0272\|nikC\|sp\|P0AFA9\|NIKC_ECOLI | 84.477 | 277 | 43 | 0 | 1 | 277 | 1 | 277 | 5.59e-163 | 449 | 100 | BAC0272\|nikC\|sp\|P0AFA9\|NIKC_ECOLI |
| 18794_chromosome | nikR | *Phytobacter diazotrophicus* | Pd-PT2 | KIHHPO_00309 | BAC0275\|nikR\|sp\|P0A6Z6\|NIKR_ECOLI | 82.576 | 132 | 23 | 0 | 1 | 132 | 1 | 132 | 1.74e-68 | 199 | 89 | BAC0275\|nikR\|sp\|P0A6Z6\|NIKR_ECOLI |
| 18794_chromosome | oqxA | *Phytobacter diazotrophicus* | Pd-PT2 | KIHHPO_03444 | BAC0294\|oqxA\|tr\|Q69HW3\|Q69HW3_ECOL | 90.537 | 391 | 37 | 0 | 1 | 391 | 1 | 391 | 0 | 683 | 100 | BAC0294\|oqxA\|tr\|Q69HW3\|Q69HW3_ECOLX |
| 18794_chromosome | oqxB | *Phytobacter diazotrophicus* | Pd-PT2 | KIHHPO_03445 | BAC0295\|oqxB\|tr\|Q69HW2\|Q69HW2_ECOL | 96.952 | 1050 | 32 | 0 | 1 | 1050 | 1 | 1050 | 0 | 2056 | 100 | BAC0295\|oqxB\|tr\|Q69HW2\|Q69HW2_ECOLX |
| 18794_chromosome | ostA/lptD | *Phytobacter diazotrophicus* | Pd-PT2 | KIHHPO_05116 | BAC0296\|ostA/lptD\|sp\|P31554\|LPTD_ECOLI | 81.783 | 785 | 138 | 4 | 9 | 789 | 1 | 784 | 0 | 1358 | 99 | BAC0296\|ostA/lptD\|sp\|P31554\|LPTD_ECOLI |
| 18794_chromosome | oxyRkp | *Phytobacter diazotrophicus* | Pd-PT2 | KIHHPO_05759 | BAC0536\|oxyRkp\|tr\|C4WZN6\|C4WZN6_KLE | 97.705 | 305 | 7 | 0 | 1 | 305 | 1 | 305 | 0 | 611 | 100 | BAC0536\|oxyRkp\|tr\|C4WZN6\|C4WZN6_KLEP |
| 18794_chromosome | pcoA | *Phytobacter diazotrophicus* | Pd-PT2 | KIHHPO_02160 | BAC0303\|pcoA\|sp\|Q47452\|PCOA_ECOLX | 100 | 605 | 0 | 0 | 1 | 605 | 1 | 605 | 0 | 1255 | 100 | BAC0303\|pcoA\|sp\|Q47452\|PCOA_ECOLX |
| 18794_chromosome | pcoB | *Phytobacter diazotrophicus* | Pd-PT2 | KIHHPO_02161 | BAC0304\|pcoB\|sp\|Q47453\|PCOB_ECOLX | 99.662 | 296 | 1 | 0 | 3 | 298 | 1 | 296 | 0 | 605 | 99 | BAC0304\|pcoB\|sp\|Q47453\|PCOB_ECOLX |
| 18794_chromosome | pcoC | *Phytobacter diazotrophicus* | Pd-PT2 | KIHHPO_02162 | BAC0305\|pcoC\|sp\|Q47454\|PCOC_ECOLX | 100 | 126 | 0 | 0 | 1 | 126 | 1 | 126 | 1,04E-75 | 256 | 100 | BAC0305\|pcoC\|sp\|Q47454\|PCOC_ECOLX |
| 18794_chromosome | pcoD | *Phytobacter diazotrophicus* | Pd-PT2 | KIHHPO_02163 | BAC0306\|pcoD\|sp\|Q47455\|PCOD_ECOLX | 100 | 309 | 0 | 0 | 1 | 309 | 1 | 309 | 0 | 612 | 100 | BAC0306\|pcoD\|sp\|Q47455\|PCOD_ECOLX |
| 18794_chromosome | pcoE | *Phytobacter diazotrophicus* | Pd-PT2 | KIHHPO_02166 | BAC0307\|pcoE\|sp\|Q47459\|PCOE_ECOLX | 90.972 | 144 | 13 | 0 | 1 | 144 | 1 | 144 | 1.94e-83 | 237 | 100 | BAC0307\|pcoE\|sp\|Q47459\|PCOE_ECOLX |
| 18794_chromosome | pcoR | *Phytobacter diazotrophicus* | Pd-PT2 | KIHHPO_02164 | BAC0308\|pcoR\|sp\|Q47456\|PCOR_ECOLX | 100 | 226 | 0 | 0 | 1 | 226 | 1 | 226 | 6,75E-153 | 457 | 100 | BAC0308\|pcoR\|sp\|Q47456\|PCOR_ECOLX |
| 18794_chromosome | pcoS | *Phytobacter diazotrophicus* | Pd-PT2 | KIHHPO_02165 | BAC0309\|pcoS\|sp\|Q47457\|PCOS_ECOLX | 98.712 | 466 | 6 | 0 | 1 | 466 | 1 | 466 | 0 | 945 | 100 | BAC0309\|pcoS\|sp\|Q47457\|PCOS_ECOLX |
| 18794_chromosome | phoB | *Phytobacter diazotrophicus* | Pd-PT2 | KIHHPO_02288 | BAC0530\|phoB\|tr\|C4X6T6\|C4X6T6_KLEPN | 90.991 | 222 | 20 | 0 | 1 | 222 | 15 | 236 | 3,26E-136 | 417 | 99 | BAC0530\|phoB\|tr\|C4X6T6\|C4X6T6_KLEPN |
| 18794_chromosome | phoR | *Phytobacter diazotrophicus* | Pd-PT2 | KIHHPO_02287 | BAC0531\|phoR\|tr\|C4X6T5\|C4X6T5_KLEPN | 81.59 | 478 | 87 | 1 | 1 | 477 | 5 | 482 | 0 | 827 | 99 | BAC0531\|phoR\|tr\|C4X6T5\|C4X6T5_KLEPN |
| 18794_chromosome | pitA | *Phytobacter diazotrophicus* | Pd-PT2 | KIHHPO_00264 | BAC0312\|pitA\|sp\|P0AFJ7\|PITA_ECOLI | 85.972 | 499 | 69 | 1 | 1 | 498 | 1 | 499 | 0 | 846 | 100 | BAC0312\|pitA\|sp\|P0AFJ7\|PITA_ECOLI |
| 18794_chromosome | pstA | *Phytobacter diazotrophicus* | Pd-PT2 | KIHHPO_05916 | BAC0315\|pstA\|sp\|P07654\|PSTA_ECOLI | 91.525 | 295 | 25 | 0 | 1 | 295 | 1 | 295 | 0 | 544 | 100 | BAC0315\|pstA\|sp\|P07654\|PSTA_ECOLI |
| 18794_chromosome | pstB | *Phytobacter diazotrophicus* | Pd-PT2 | KIHHPO_05917 | BAC0316\|pstB\|sp\|P0AAH0\|PSTB_ECOLI | 97.276 | 257 | 7 | 0 | 1 | 257 | 1 | 257 | 0 | 526 | 100 | BAC0316\|pstB\|sp\|P0AAH0\|PSTB_ECOLI |
| 18794_chromosome | pstC | *Phytobacter diazotrophicus* | Pd-PT2 | KIHHPO_05915 | BAC0317\|pstC\|sp\|P0AGH8\|PSTC_ECOLI | 94.984 | 319 | 16 | 0 | 1 | 319 | 1 | 319 | 0 | 594 | 100 | BAC0317\|pstC\|sp\|P0AGH8\|PSTC_ECOLI |
| 18794_chromosome | pstS | *Phytobacter diazotrophicus* | Pd-PT2 | KIHHPO_05914 | BAC0318\|pstS\|sp\|P0AG82\|PSTS_ECOLI | 87.861 | 346 | 42 | 0 | 1 | 346 | 1 | 346 | 0 | 602 | 100 | BAC0318\|pstS\|sp\|P0AG82\|PSTS_ECOLI |
| 18794_chromosome | rcnR/yohL | *Phytobacter diazotrophicus* | Pd-PT2 | KIHHPO_01436 | BAC0332\|rcnR/yohL\|sp\|P64530\|RCNR_ECO | 87.778 | 90 | 11 | 0 | 1 | 90 | 1 | 90 | 2,23E-39 | 161 | 100 | BAC0332\|rcnR/yohL\|sp\|P64530\|RCNR_ECOL |
| 18794_chromosome | robA | *Phytobacter diazotrophicus* | Pd-PT2 | KIHHPO_05185 | BAC0334\|robA\|sp\|P0ACI0\|ROB_ECOLI | 81.661 | 289 | 53 | 0 | 1 | 289 | 1 | 289 | 0 | 496 | 100 | BAC0334\|robA\|sp\|P0ACI0\|ROB_ECOLI |
| 18794_chromosome | rpoS | *Phytobacter diazotrophicus* | Pd-PT2 | KIHHPO_01187 | BAC0335\|rpoS\|sp\|P35540\|RPOS_SHIFL | 98.788 | 330 | 4 | 0 | 1 | 330 | 1 | 330 | 0 | 652 | 100 | BAC0335\|rpoS\|sp\|P35540\|RPOS_SHIFL |
| 18794_chromosome | silA | *Phytobacter diazotrophicus* | Pd-PT2 | KIHHPO_02153 | BAC0341\|silA\|sp\|Q9ZHC9\|SILA_SALTM | 99.237 | 1048 | 8 | 0 | 1 | 1048 | 1 | 1048 | 0 | 2106 | 100 | BAC0341\|silA\|sp\|Q9ZHC9\|SILA_SALTM |
| 18794_chromosome | silB | *Phytobacter diazotrophicus* | Pd-PT2 | KIHHPO_02152 | BAC0342\|silB\|sp\|Q9ZHD0\|SILB_SALTM | 96.977 | 430 | 13 | 0 | 1 | 430 | 1 | 430 | 0 | 862 | 100 | BAC0342\|silB\|sp\|Q9ZHD0\|SILB_SALTM |
| 18794_chromosome | silC | *Phytobacter diazotrophicus* | Pd-PT2 | KIHHPO_02150 | BAC0343\|silC\|sp\|Q9ZHD2\|SILC_SALTM | 99.349 | 461 | 3 | 0 | 1 | 461 | 1 | 461 | 0 | 931 | 100 | BAC0343\|silC\|sp\|Q9ZHD2\|SILC_SALTM |
| 18794_chromosome | silE | *Phytobacter diazotrophicus* | Pd-PT2 | KIHHPO_02147 | BAC0344\|silE\|sp\|Q9Z4N3\|SILE_SALTM | 92.308 | 143 | 11 | 0 | 1 | 143 | 1 | 143 | 6,07E-81 | 268 | 100 | BAC0344\|silE\|sp\|Q9Z4N3\|SILE_SALTM |
| 18794_chromosome | silF | *Phytobacter diazotrophicus* | Pd-PT2 | KIHHPO_02151 | tr\|R4WBT7\|R4WBT7_KLEPN | 99.145 | 117 | 1 | 0 | 1 | 117 | 1 | 117 | 1.41e-84 | 237 | 100 | tr\|R4WBT7\|R4WBT7_KLEPN |
| 18794_chromosome | silP | *Phytobacter diazotrophicus* | Pd-PT2 | KIHHPO_02155 | BAC0346\|silP\|sp\|Q9ZHC7\|SILP_SALTM | 96.324 | 816 | 27 | 2 | 1 | 815 | 11 | 824 | 0 | 1590 | 100 | BAC0346\|silP\|sp\|Q9ZHC7\|SILP_SALTM |
| 18794_chromosome | silR | *Phytobacter diazotrophicus* | Pd-PT2 | KIHHPO_02149 | BAC0347\|silR\|sp\|Q9ZHD3\|SILR_SALTM | 95.175 | 228 | 9 | 2 | 1 | 226 | 1 | 228 | 1,20E-138 | 424 | 100 | BAC0347\|silR\|sp\|Q9ZHD3\|SILR_SALTM |

| | | | | | | | | | | | | | | | | | |
|---|---|---|---|---|---|---|---|---|---|---|---|---|---|---|---|---|---|
| 18794_chromosome | silS | *Phytobacter diazotrophicus* | Pd-PT2 | KIHHPO_02148 | BAC0348\|silS\|sp\|Q9ZHD4\|SILS_SALTM | 93.737 | 495 | 27 | 3 | 1 | 491 | 1 | 495 | 0 | 932 | 100 | BAC0348\|silS\|sp\|Q9ZHD4\|SILS_SALTM |
| 18794_chromosome | smdA | *Phytobacter diazotrophicus* | Pd-PT2 | KIHHPO_04687 | BAC0353\|smdA\|tr\|A7VN01\|A7VN01_SERMA | 81.261 | 587 | 110 | 0 | 1 | 587 | 1 | 587 | 0 | 951 | 100 | BAC0353\|smdA\|tr\|A7VN01\|A7VN01_SERMA |
| 18794_chromosome | sodA | *Phytobacter diazotrophicus* | Pd-PT2 | KIHHPO_05818 | BAC0368\|sodA\|sp\|P00448\|SODM_ECOLI | 97.087 | 206 | 6 | 0 | 1 | 206 | 1 | 206 | 1,32E-136 | 417 | 100 | BAC0368\|sodA\|sp\|P00448\|SODM_ECOLI |
| 18794_chromosome | sodB | *Phytobacter diazotrophicus* | Pd-PT2 | KIHHPO_02516 | BAC0707\|sodB\|sp\|P0AGD3\|SODF_ECOLI | 90.674 | 193 | 18 | 0 | 1 | 193 | 1 | 193 | 2,05E-117 | 367 | 100 | BAC0707\|sodB\|sp\|P0AGD3\|SODF_ECOLI |
| 18794_chromosome | soxR | *Phytobacter diazotrophicus* | Pd-PT2 | KIHHPO_05533 | BAC0370\|soxR\|sp\|P0ACS2\|SOXR_ECOLI | 88.816 | 152 | 17 | 0 | 1 | 152 | 1 | 152 | 7,89E-86 | 281 | 100 | BAC0370\|soxR\|sp\|P0ACS2\|SOXR_ECOLI |
| 18794_chromosome | soxS | *Phytobacter diazotrophicus* | Pd-PT2 | KIHHPO_05534 | BAC0371\|soxS\|sp\|P0A9E2\|SOXS_ECOLI | 90.476 | 105 | 10 | 0 | 1 | 105 | 1 | 105 | 3.8e-69 | 197 | 98 | BAC0371\|soxS\|sp\|P0A9E2\|SOXS_ECOLI |
| 18794_chromosome | sugE | *Phytobacter diazotrophicus* | Pd-PT2 | KIHHPO_05469 | BAC0378\|sugE\|sp\|P69937\|SUGE_ECOLI | 87.5 | 104 | 13 | 0 | 1 | 104 | 1 | 104 | 3.32e-59 | 172 | 99 | BAC0378\|sugE\|sp\|P69937\|SUGE_ECOLI |
| 18794_chromosome | tolC | *Phytobacter diazotrophicus* | Pd-PT2 | KIHHPO_00818 | BAC0393\|tolC\|sp\|P02930\|TOLC_ECOLI | 86.57 | 484 | 61 | 2 | 1 | 480 | 1 | 484 | 0 | 823 | 99 | BAC0393\|tolC\|sp\|P02930\|TOLC_ECOLI |
| 18794_chromosome | ychH | *Phytobacter diazotrophicus* | Pd-PT2 | KIHHPO_03272 | BAC0434\|ychH\|sp\|P0AB49\|YCHH_ECOLI | 86.957 | 92 | 11 | 1 | 1 | 91 | 1 | 92 | 1,89E-30 | 139 | 100 | BAC0434\|ychH\|sp\|P0AB49\|YCHH_ECOLI |
| 18794_chromosome | yieF | *Phytobacter diazotrophicus* | Pd-PT2 | KIHHPO_05924 | BAC0541\|yieF\|sp\|P0AGE6\|YIEF_ECOLI | 86.631 | 187 | 25 | 0 | 1 | 187 | 1 | 187 | 2.62e-122 | 338 | 99 | BAC0541\|yieF\|sp\|P0AGE6\|YIEF_ECOLI |
| 18794_chromosome | zntR/yhdM | *Phytobacter diazotrophicus* | Pd-PT2 | KIHHPO_00483 | BAC0462\|zntR/yhdM\|sp\|P0ACS5\|ZNTR_ECO | 86.861 | 137 | 18 | 0 | 1 | 137 | 1 | 137 | 9.85e-90 | 252 | 99 | BAC0462\|zntR/yhdM\|sp\|P0ACS5\|ZNTR_ECO |
| 18794_chromosome | znuB/yebI | *Phytobacter diazotrophicus* | Pd-PT2 | KIHHPO_03768 | BAC0464\|znuB/yebI\|sp\|P39832\|ZNUB_ECOL | 93.487 | 261 | 17 | 0 | 1 | 261 | 1 | 261 | 2,13E-159 | 479 | 100 | BAC0464\|znuB/yebI\|sp\|P39832\|ZNUB_ECOL |
| 18794_chromosome | znuC/yebM | *Phytobacter diazotrophicus* | Pd-PT2 | KIHHPO_03767 | BAC0465\|znuC/yebM\|sp\|P0A9X1\|ZNUC_EC | 88.4 | 250 | 29 | 0 | 1 | 250 | 1 | 250 | 5,21E-150 | 452 | 99 | BAC0465\|znuC/yebM\|sp\|P0A9X1\|ZNUC_ECO |
| 18794_chromosome | zraR/hydH | *Phytobacter diazotrophicus* | Pd-PT2 | KIHHPO_04487 | BAC0467\|zraR/hydH\|sp\|P14375\|ZRAR_ECO | 87.5 | 8 | 1 | 0 | 6 | 13 | 320 | 327 | 6 | 18.1 | 93 | BAC0467\|zraR/hydH\|sp\|P14375\|ZRAR_ECOL |
| 18794_chromosome | zraR/hydH | *Phytobacter diazotrophicus* | Pd-PT2 | KIHHPO_05607 | BAC0467\|zraR/hydH\|sp\|P14375\|ZRAR_ECO | 83.521 | 443 | 71 | 1 | 1 | 443 | 1 | 441 | 0 | 746 | 100 | BAC0467\|zraR/hydH\|sp\|P14375\|ZRAR_ECOL |
| 18794_chromosome | zupT/ygiE | *Phytobacter diazotrophicus* | Pd-PT2 | KIHHPO_00814 | BAC0469\|zupT/ygiE\|sp\|P0A8H3\|ZUPT_ECO | 88.803 | 259 | 27 | 1 | 1 | 259 | 1 | 257 | 9,00E-142 | 431 | 100 | BAC0469\|zupT/ygiE\|sp\|P0A8H3\|ZUPT_ECOL |
| 18794_chromosome | zur/yjbK | *Phytobacter diazotrophicus* | Pd-PT2 | KIHHPO_05553 | BAC0470\|zur/yjbK\|sp\|P0AC51\|ZUR_ECOLI | 88.304 | 171 | 20 | 0 | 1 | 171 | 1 | 171 | 2.17e-114 | 317 | 100 | BAC0470\|zur/yjbK\|sp\|P0AC51\|ZUR_ECOLI |
| 18828_chromosome | acrA | *Phytobacter diazotrophicus* | Pd-PT1a | IMIABH_04449 | BAC0005\|acrA\|sp\|P0AE06\|ACRA_ECOLI | 84.171 | 398 | 62 | 1 | 1 | 398 | 1 | 397 | 0 | 642 | 100 | BAC0005\|acrA\|sp\|P0AE06\|ACRA_ECOLI |
| 18828_chromosome | acrB | *Phytobacter diazotrophicus* | Pd-PT1a | IMIABH_04450 | BAC0006\|acrB\|sp\|P31224\|ACRB_ECOLI | 89.228 | 1049 | 113 | 0 | 1 | 1049 | 1 | 1049 | 0 | 1907 | 100 | BAC0006\|acrB\|sp\|P31224\|ACRB_ECOLI |
| 18828_chromosome | acrD | *Phytobacter diazotrophicus* | Pd-PT1a | IMIABH_01453 | BAC0563\|acrD\|tr\|Q8ZN77\|Q8ZN77_SALTY | 90.725 | 1035 | 96 | 0 | 1 | 1035 | 1 | 1035 | 0 | 1945 | 99 | BAC0563\|acrD\|tr\|Q8ZN77\|Q8ZN77_SALTY |
| 18828_chromosome | actP/yjcG | *Phytobacter diazotrophicus* | Pd-PT1a | IMIABH_05296 | BAC0564\|actP/yjcG\|sp\|P32705\|ACTP_ECOL | 90.71 | 549 | 51 | 0 | 1 | 549 | 1 | 549 | 0 | 1009 | 100 | BAC0564\|actP/yjcG\|sp\|P32705\|ACTP_ECOLI |
| 18828_chromosome | arsB | *Phytobacter diazotrophicus* | Pd-PT1a | IMIABH_03047 | BAC0577\|arsB\|sp\|P74985\|ARSB_YEREN | 90.443 | 429 | 41 | 0 | 1 | 429 | 1 | 429 | 0 | 769 | 100 | BAC0577\|arsB\|sp\|P74985\|ARSB_YEREN |
| 18828_chromosome | arsC | *Phytobacter diazotrophicus* | Pd-PT1a | IMIABH_02510 | BAC0584\|arsC\|sp\|O50595\|ARSC_ACIMA | 92.199 | 141 | 11 | 0 | 1 | 141 | 1 | 141 | 3,26E-80 | 269 | 100 | BAC0584\|arsC\|sp\|O50595\|ARSC_ACIMA |
| 18828_chromosome | arsC | *Phytobacter diazotrophicus* | Pd-PT1a | IMIABH_03048 | BAC0584\|arsC\|sp\|O50595\|ARSC_ACIMA | 83.688 | 141 | 23 | 0 | 1 | 141 | 1 | 141 | 3,01E-75 | 256 | 100 | BAC0584\|arsC\|sp\|O50595\|ARSC_ACIMA |
| 18828_chromosome | arsH | *Phytobacter diazotrophicus* | Pd-PT1a | IMIABH_03045 | BAC0034\|arsH\|tr\|E8PS81\|E8PS81_YERPE | 92.241 | 232 | 18 | 0 | 1 | 232 | 1 | 232 | 7,10E-150 | 450 | 100 | BAC0034\|arsH\|tr\|E8PS81\|E8PS81_YERPE |
| 18828_chromosome | arsR | *Phytobacter diazotrophicus* | Pd-PT1a | IMIABH_03046 | BAC0588\|arsR\|tr\|P74986\|P74986_YEREN | 82.178 | 101 | 17 | 1 | 1 | 100 | 1 | 101 | 9.43e-59 | 172 | 94 | BAC0588\|arsR\|tr\|P74986\|P74986_YEREN |
| 18828_chromosome | baeR | *Phytobacter diazotrophicus* | Pd-PT1a | IMIABH_01790 | BAC0039\|baeR\|sp\|P69228\|BAER_ECOLI | 93.75 | 240 | 15 | 0 | 1 | 240 | 1 | 240 | 7,63E-154 | 461 | 100 | BAC0039\|baeR\|sp\|P69228\|BAER_ECOLI |
| 18828_chromosome | bcr | *Phytobacter diazotrophicus* | Pd-PT1a | IMIABH_01683 | BAC0041\|bcr\|sp\|P28246\|BCR_ECOLI | 85.859 | 396 | 56 | 0 | 1 | 396 | 1 | 396 | 0 | 662 | 99 | BAC0041\|bcr\|sp\|P28246\|BCR_ECOLI |
| 18828_chromosome | bhsA/ycfR/com | *Phytobacter diazotrophicus* | Pd-PT1a | IMIABH_02166 | BAC0049\|bhsA/ycfR/comC\|sp\|P0AB40\|BHSA | 81.176 | 85 | 16 | 0 | 1 | 85 | 1 | 85 | 2,21E-31 | 141 | 100 | BAC0049\|bhsA/ycfR/comC\|sp\|P0AB40\|BHSA_ |
| 18828_chromosome | copA | *Phytobacter diazotrophicus* | Pd-PT1a | IMIABH_04427 | BAC0725\|copA\|sp\|Q59385\|COPA_ECOLI | 85.252 | 834 | 122 | 1 | 1 | 833 | 1 | 834 | 0 | 1394 | 100 | BAC0725\|copA\|sp\|Q59385\|COPA_ECOLI |
| 18828_chromosome | corA | *Phytobacter diazotrophicus* | Pd-PT1a | IMIABH_05469 | BAC0641\|corA\|sp\|P0A2R8\|CORA_SALTY | 95.253 | 316 | 15 | 0 | 1 | 316 | 1 | 316 | 0 | 616 | 100 | BAC0641\|corA\|sp\|P0A2R8\|CORA_SALTY |
| 18828_chromosome | corC | *Phytobacter diazotrophicus* | Pd-PT1a | IMIABH_03996 | BAC0088\|corC\|sp\|P0A2L3\|CORC_SALTY | 93.836 | 292 | 17 | 1 | 1 | 291 | 1 | 292 | 0 | 529 | 100 | BAC0088\|corC\|sp\|P0A2L3\|CORC_SALTY |
| 18828_chromosome | corD | *Phytobacter diazotrophicus* | Pd-PT1a | IMIABH_04872 | BAC0644\|corD\|sp\|Q56017\|APAG_SALTY | 84.8 | 125 | 19 | 0 | 1 | 125 | 1 | 125 | 2.34e-77 | 220 | 100 | BAC0644\|corD\|sp\|Q56017\|APAG_SALTY |
| 18828_chromosome | cpxA | *Phytobacter diazotrophicus* | Pd-PT1a | IMIABH_05591 | BAC0532\|cpxA\|tr\|C4WZK5\|C4WZK5_KLEPN | 94.53 | 457 | 25 | 0 | 1 | 457 | 1 | 457 | 0 | 822 | 100 | BAC0532\|cpxA\|tr\|C4WZK5\|C4WZK5_KLEPN |
| 18828_chromosome | cpxR | *Phytobacter diazotrophicus* | Pd-PT1a | IMIABH_05590 | BAC0533\|cpxR\|tr\|C4WZK6\|C4WZK6_KLEPN | 96.121 | 232 | 9 | 0 | 1 | 232 | 1 | 232 | 4.62e-155 | 425 | 100 | BAC0533\|cpxR\|tr\|C4WZK6\|C4WZK6_KLEPN |
| 18828_chromosome | cueR/ybbI | *Phytobacter diazotrophicus* | Pd-PT1a | IMIABH_04385 | BAC0105\|cueR/ybbI\|sp\|P0A9G4\|CUER_ECO | 84.328 | 134 | 21 | 0 | 1 | 134 | 1 | 134 | 2.71e-86 | 243 | 97 | BAC0105\|cueR/ybbI\|sp\|P0A9G4\|CUER_ECOL |
| 18828_chromosome | cutA | *Phytobacter diazotrophicus* | Pd-PT1a | IMIABH_05208 | BAC0113\|cutA\|sp\|P69488\|CUTA_ECOLI | 80.392 | 102 | 20 | 0 | 6 | 107 | 11 | 112 | 8.94e-61 | 177 | 95 | BAC0113\|cutA\|sp\|P69488\|CUTA_ECOLI |
| 18828_chromosome | cutE/lnt | *Phytobacter diazotrophicus* | Pd-PT1a | IMIABH_03997 | BAC0115\|cutE/lnt\|sp\|P23930\|LNT_ECOLI | 83.398 | 512 | 85 | 0 | 1 | 512 | 1 | 512 | 0 | 882 | 100 | BAC0115\|cutE/lnt\|sp\|P23930\|LNT_ECOLI |
| 18828_chromosome | dsbA | *Phytobacter diazotrophicus* | Pd-PT1a | IMIABH_05651 | BAC0136\|dsbA\|sp\|P0AEG4\|DSBA_ECOLI | 80.769 | 208 | 39 | 1 | 1 | 207 | 1 | 208 | 3,51E-114 | 360 | 100 | BAC0136\|dsbA\|sp\|P0AEG4\|DSBA_ECOLI |
| 18828_chromosome | dsbB | *Phytobacter diazotrophicus* | Pd-PT1a | IMIABH_03332 | BAC0137\|dsbB\|sp\|P0A6M2\|DSBB_ECOLI | 82.955 | 176 | 30 | 0 | 1 | 176 | 1 | 176 | 1.18e-112 | 313 | 100 | BAC0137\|dsbB\|sp\|P0A6M2\|DSBB_ECOLI |
| 18828_chromosome | dsbC | *Phytobacter diazotrophicus* | Pd-PT1a | IMIABH_00952 | BAC0138\|dsbC\|sp\|P0AEG6\|DSBC_ECOLI | 82.278 | 237 | 41 | 1 | 1 | 237 | 1 | 236 | 5,42E-135 | 412 | 100 | BAC0138\|dsbC\|sp\|P0AEG6\|DSBC_ECOLI |
| 18828_chromosome | emmdR | *Phytobacter diazotrophicus* | Pd-PT1a | IMIABH_01917 | BAC0146\|emmdR\|tr\|D5CJ69\|D5CJ69_ENTC | 89.542 | 459 | 48 | 0 | 1 | 459 | 1 | 459 | 0 | 825 | 99 | BAC0146\|emmdR\|tr\|D5CJ69\|D5CJ69_ENTCC |
| 18828_chromosome | emrA | *Phytobacter diazotrophicus* | Pd-PT1a | IMIABH_01219 | BAC0147\|emrA\|sp\|P27303\|EMRA_ECOLI | 83.077 | 390 | 66 | 0 | 1 | 390 | 1 | 390 | 0 | 659 | 100 | BAC0147\|emrA\|sp\|P27303\|EMRA_ECOLI |
| 18828_chromosome | emrB | *Phytobacter diazotrophicus* | Pd-PT1a | IMIABH_01218 | BAC0148\|emrB\|sp\|P0AEJ0\|EMRB_ECOLI | 94.024 | 502 | 30 | 0 | 1 | 502 | 1 | 502 | 0 | 939 | 98 | BAC0148\|emrB\|sp\|P0AEJ0\|EMRB_ECOLI |
| 18828_chromosome | emrD | *Phytobacter diazotrophicus* | Pd-PT1a | IMIABH_00027 | BAC0149\|emrD\|sp\|P31442\|EMRD_ECOLI | 82.308 | 390 | 69 | 0 | 1 | 390 | 1 | 390 | 0 | 566 | 94 | BAC0149\|emrD\|sp\|P31442\|EMRD_ECOLI |
| 18828_chromosome | emrR | *Phytobacter diazotrophicus* | Pd-PT1a | IMIABH_01220 | BAC0559\|emrR\|sp\|P0ACR9\|MPRA_ECOLI | 91.429 | 175 | 15 | 0 | 1 | 175 | 1 | 175 | 1,52E-105 | 335 | 99 | BAC0559\|emrR\|sp\|P0ACR9\|MPRA_ECOLI |
| 18828_chromosome | fabI | *Phytobacter diazotrophicus* | Pd-PT1a | IMIABH_02611 | BAC0156\|fabI\|sp\|P0AEK4\|FABI_ECOLI | 93.893 | 262 | 16 | 0 | 1 | 262 | 1 | 262 | 0 | 510 | 100 | BAC0156\|fabI\|sp\|P0AEK4\|FABI_ECOLI |
| 18828_chromosome | fieF/yiip | *Phytobacter diazotrophicus* | Pd-PT1a | IMIABH_05588 | BAC0167\|fieF/yiip\|sp\|P69380\|FIEF_ECOLI | 88.356 | 292 | 34 | 0 | 1 | 292 | 1 | 292 | 0 | 516 | 99 | BAC0167\|fieF/yiip\|sp\|P69380\|FIEF_ECOLI |
| 18828_chromosome | glpF | *Phytobacter diazotrophicus* | Pd-PT1a | IMIABH_05575 | BAC0181\|glpF\|sp\|P0AER0\|GLPF_ECOLI | 89.362 | 282 | 29 | 1 | 1 | 282 | 1 | 281 | 0 | 515 | 100 | BAC0181\|glpF\|sp\|P0AER0\|GLPF_ECOLI |
| 18828_chromosome | ibpA | *Phytobacter diazotrophicus* | Pd-PT1a | IMIABH_00017 | BAC0194\|ibpA\|sp\|P0C054\|IBPA_ECOLI | 94.161 | 137 | 8 | 0 | 1 | 137 | 1 | 137 | 9,34E-80 | 265 | 100 | BAC0194\|ibpA\|sp\|P0C054\|IBPA_ECOLI |
| 18828_chromosome | ibpB | *Phytobacter diazotrophicus* | Pd-PT1a | IMIABH_00018 | BAC0195\|ibpB\|sp\|P0C058\|IBPB_ECOLI | 80.986 | 142 | 27 | 0 | 1 | 142 | 1 | 142 | 2,54E-70 | 244 | 100 | BAC0195\|ibpB\|sp\|P0C058\|IBPB_ECOLI |
| 18828_chromosome | iclR | *Phytobacter diazotrophicus* | Pd-PT1a | IMIABH_05368 | BAC0196\|iclR\|sp\|P16528\|ICLR_ECOLI | 87.591 | 274 | 34 | 0 | 1 | 274 | 1 | 274 | 0 | 497 | 99 | BAC0196\|iclR\|sp\|P16528\|ICLR_ECOLI |
| 18828_chromosome | kexD | *Phytobacter diazotrophicus* | Pd-PT1a | IMIABH_02432 | BAC0492\|kexD\|tr\|A6TA71\|A6TA71_KLEP7 | 85.921 | 1037 | 146 | 0 | 1 | 1037 | 1 | 1037 | 0 | 1835 | 99 | BAC0492\|kexD\|tr\|A6TA71\|A6TA71_KLEP7 |
| 18828_chromosome | kpnE | *Phytobacter diazotrophicus* | Pd-PT1a | IMIABH_02530 | BAC0476\|kpnE\|tr\|C4X7Z3\|C4X7Z3_KLEPN | 81.667 | 120 | 22 | 0 | 1 | 120 | 1 | 120 | 1.63e-65 | 189 | 100 | BAC0476\|kpnE\|tr\|C4X7Z3\|C4X7Z3_KLEPN |
| 18828_chromosome | kpnF | *Phytobacter diazotrophicus* | Pd-PT1a | IMIABH_02531 | BAC0477\|kpnF\|tr\|C4X7Z4\|C4X7Z4_KLEPN | 83.486 | 109 | 18 | 0 | 1 | 109 | 1 | 109 | 6.4e-63 | 182 | 100 | BAC0477\|kpnF\|tr\|C4X7Z4\|C4X7Z4_KLEPN |
| 18828_chromosome | kpnO | *Phytobacter diazotrophicus* | Pd-PT1a | IMIABH_01664 | BAC0529\|kpnO\|tr\|C4XBC3\|C4XBC3_KLEPN | 82.4 | 375 | 54 | 3 | 1 | 373 | 1 | 365 | 0 | 606 | 100 | BAC0529\|kpnO\|tr\|C4XBC3\|C4XBC3_KLEPN |
| 18828_chromosome | marA | *Phytobacter diazotrophicus* | Pd-PT1a | IMIABH_02934 | BAC0560\|marA\|sp\|P0ACH5\|MARA_ECOLI | 92.126 | 127 | 10 | 0 | 1 | 127 | 1 | 127 | 2,63E-71 | 245 | 100 | BAC0560\|marA\|sp\|P0ACH5\|MARA_ECOLI |
| 18828_chromosome | marR | *Phytobacter diazotrophicus* | Pd-PT1a | IMIABH_02933 | BAC0561\|marR\|sp\|P27245\|MARR_ECOLI | 86.806 | 144 | 19 | 0 | 11 | 154 | 1 | 144 | 8.17e-94 | 263 | 94 | BAC0561\|marR\|sp\|P27245\|MARR_ECOLI |
| 18828_chromosome | mdfA/cmr | *Phytobacter diazotrophicus* | Pd-PT1a | IMIABH_03796 | BAC0208\|mdfA/cmr\|sp\|P0AEY8\|MDFA_ECO | 87.286 | 409 | 52 | 0 | 1 | 409 | 1 | 409 | 0 | 716 | 99 | BAC0208\|mdfA/cmr\|sp\|P0AEY8\|MDFA_ECOL |
| 18828_chromosome | mdtB/yegN | *Phytobacter diazotrophicus* | Pd-PT1a | IMIABH_01794 | BAC0211\|mdtB/yegN\|sp\|P76398\|MDTB_ECO | 90.192 | 1040 | 102 | 0 | 1 | 1040 | 1 | 1040 | 0 | 1837 | 100 | BAC0211\|mdtB/yegN\|sp\|P76398\|MDTB_ECOL |
| 18828_chromosome | mdtC/yegO | *Phytobacter diazotrophicus* | Pd-PT1a | IMIABH_01793 | BAC0212\|mdtC/yegO\|sp\|P76399\|MDTC_ECO | 89.561 | 1025 | 107 | 0 | 1 | 1025 | 1 | 1025 | 0 | 1819 | 100 | BAC0212\|mdtC/yegO\|sp\|P76399\|MDTC_ECO |
| 18828_chromosome | mdtG/yceE | *Phytobacter diazotrophicus* | Pd-PT1a | IMIABH_02103 | BAC0215\|mdtG/yceE\|sp\|P25744\|MDTG_ECO | 83.168 | 404 | 68 | 0 | 2 | 405 | 5 | 408 | 0 | 660 | 99 | BAC0215\|mdtG/yceE\|sp\|P25744\|MDTG_ECO |
| 18828_chromosome | mdtK/ydhE | *Phytobacter diazotrophicus* | Pd-PT1a | IMIABH_02330 | BAC0218\|mdtK/ydhE\|sp\|P37340\|MDTK_ECO | 89.278 | 457 | 49 | 0 | 1 | 457 | 1 | 457 | 0 | 814 | 100 | BAC0218\|mdtK/ydhE\|sp\|P37340\|MDTK_ECOL |
| 18828_chromosome | mgtA | *Phytobacter diazotrophicus* | Pd-PT1a | IMIABH_05080 | BAC0087\|mgtA\|sp\|P0ABB8\|ATMA_ECOLI | 85.128 | 901 | 131 | 1 | 1 | 901 | 1 | 898 | 0 | 1600 | 100 | BAC0087\|mgtA\|sp\|P0ABB8\|ATMA_ECOLI |
| 18828_chromosome | mntH/yfeP | *Phytobacter diazotrophicus* | Pd-PT1a | IMIABH_01494 | BAC0251\|mntH/yfeP\|sp\|P0A769\|MNTH_ECO | 90.291 | 412 | 40 | 0 | 1 | 412 | 1 | 412 | 0 | 731 | 100 | BAC0251\|mntH/yfeP\|sp\|P0A769\|MNTH_ECOL |
| 18828_chromosome | mntP/yebN | *Phytobacter diazotrophicus* | Pd-PT1a | IMIABH_03359 | BAC0252\|mntP/yebN\|sp\|P76264\|MNTP_ECO | 82.796 | 186 | 32 | 0 | 1 | 186 | 1 | 186 | 2.72e-113 | 316 | 99 | BAC0252\|mntP/yebN\|sp\|P76264\|MNTP_ECO |
| 18828_chromosome | mntR | *Phytobacter diazotrophicus* | Pd-PT1a | IMIABH_03855 | BAC0253\|mntR\|sp\|P0A9F1\|MNTR_ECOLI | 89.542 | 153 | 15 | 1 | 1 | 152 | 1 | 153 | 6,73E-81 | 269 | 97 | BAC0253\|mntR\|sp\|P0A9F1\|MNTR_ECOLI |
| 18828_chromosome | modA | *Phytobacter diazotrophicus* | Pd-PT1a | IMIABH_03913 | BAC0609\|modA\|sp\|P37329\|MODA_ECOLI | 83.529 | 255 | 42 | 0 | 1 | 255 | 1 | 255 | 6.3e-160 | 439 | 99 | BAC0609\|modA\|sp\|P37329\|MODA_ECOLI |
| 18828_chromosome | modB | *Phytobacter diazotrophicus* | Pd-PT1a | IMIABH_03912 | BAC0610\|modB\|sp\|P0AF01\|MODB_ECOLI | 91.703 | 229 | 19 | 0 | 1 | 229 | 1 | 229 | 1.23e-140 | 388 | 100 | BAC0610\|modB\|sp\|P0AF01\|MODB_ECOLI |
| 18828_chromosome | modC | *Phytobacter diazotrophicus* | Pd-PT1a | IMIABH_03911 | BAC0611\|modC\|sp\|P09833\|MODC_ECOLI | 85.795 | 352 | 50 | 0 | 1 | 352 | 1 | 352 | 0 | 583 | 100 | BAC0611\|modC\|sp\|P09833\|MODC_ECOLI |
| 18828_chromosome | modE | *Phytobacter diazotrophicus* | Pd-PT1a | IMIABH_03916 | BAC0608\|modE\|sp\|P0A9G8\|MODE_ECOLI | 82.061 | 262 | 47 | 0 | 1 | 262 | 1 | 262 | 1.69e-141 | 393 | 100 | BAC0608\|modE\|sp\|P0A9G8\|MODE_ECOLI |
| 18828_chromosome | nfsA | *Phytobacter diazotrophicus* | Pd-PT1a | IMIABH_03780 | BAC0540\|nfsA\|sp\|P17117\|NFSA_ECOLI | 81.667 | 240 | 44 | 0 | 1 | 240 | 1 | 240 | 3,13E-128 | 398 | 100 | BAC0540\|nfsA\|sp\|P17117\|NFSA_ECOLI |
| 18828_chromosome | nikA | *Phytobacter diazotrophicus* | Pd-PT1a | IMIABH_00321 | BAC0270\|nikA\|sp\|P33590\|NIKA_ECOLI | 80.88 | 523 | 100 | 0 | 1 | 523 | 2 | 524 | 0 | 899 | 100 | BAC0270\|nikA\|sp\|P33590\|NIKA_ECOLI |
| 18828_chromosome | nikB | *Phytobacter diazotrophicus* | Pd-PT1a | IMIABH_00320 | BAC0271\|nikB\|sp\|P33591\|NIKB_ECOLI | 84.076 | 314 | 50 | 0 | 1 | 314 | 1 | 314 | 0 | 548 | 100 | BAC0271\|nikB\|sp\|P33591\|NIKB_ECOLI |
| 18828_chromosome | nikC | *Phytobacter diazotrophicus* | Pd-PT1a | IMIABH_00319 | BAC0272\|nikC\|sp\|P0AFA9\|NIKC_ECOLI | 84.477 | 277 | 43 | 0 | 1 | 277 | 1 | 277 | 5.59e-163 | 449 | 100 | BAC0272\|nikC\|sp\|P0AFA9\|NIKC_ECOLI |
| 18828_chromosome | nikR | *Phytobacter diazotrophicus* | Pd-PT1a | IMIABH_00316 | BAC0275\|nikR\|sp\|P0A6Z6\|NIKR_ECOLI | 81.818 | 132 | 24 | 0 | 1 | 132 | 1 | 132 | 2.55e-68 | 198 | 89 | BAC0275\|nikR\|sp\|P0A6Z6\|NIKR_ECOLI |
| 18828_chromosome | oqxA | *Phytobacter diazotrophicus* | Pd-PT1a | IMIABH_03223 | BAC0294\|oqxA\|tr\|Q69HW3\|Q69HW3_ECOL | 90.537 | 391 | 37 | 0 | 1 | 391 | 1 | 391 | 0 | 684 | 100 | BAC0294\|oqxA\|tr\|Q69HW3\|Q69HW3_ECOLX |
| 18828_chromosome | oqxB | *Phytobacter diazotrophicus* | Pd-PT1a | IMIABH_03224 | BAC0295\|oqxB\|tr\|Q69HW2\|Q69HW2_ECOL | 96.952 | 1050 | 32 | 0 | 1 | 1050 | 1 | 1050 | 0 | 2056 | 100 | BAC0295\|oqxB\|tr\|Q69HW2\|Q69HW2_ECOLX |
| 18828_chromosome | ostA/lptD | *Phytobacter diazotrophicus* | Pd-PT1a | IMIABH_04868 | BAC0296\|ostA/lptD\|sp\|P31554\|LPTD_ECOLI | 82.398 | 784 | 134 | 3 | 9 | 788 | 1 | 784 | 0 | 1366 | 99 | BAC0296\|ostA/lptD\|sp\|P31554\|LPTD_ECOLI |
| 18828_chromosome | oxyRkp | *Phytobacter diazotrophicus* | Pd-PT1a | IMIABH_05537 | BAC0536\|oxyRkp\|tr\|C4WZN6\|C4WZN6_KLE | 97.705 | 305 | 7 | 0 | 1 | 305 | 1 | 305 | 0 | 611 | 100 | BAC0536\|oxyRkp\|tr\|C4WZN6\|C4WZN6_KLEP |
| 18828_chromosome | pcoA | *Phytobacter diazotrophicus* | Pd-PT1a | IMIABH_02038 | BAC0303\|pcoA\|sp\|Q47452\|PCOA_ECOLX | 100 | 605 | 0 | 0 | 1 | 605 | 1 | 605 | 0 | 1255 | 100 | BAC0303\|pcoA\|sp\|Q47452\|PCOA_ECOLX |
| 18828_chromosome | pcoB | *Phytobacter diazotrophicus* | Pd-PT1a | IMIABH_02039 | BAC0304\|pcoB\|sp\|Q47453\|PCOB_ECOLX | 100 | 296 | 0 | 0 | 3 | 298 | 1 | 296 | 0 | 609 | 99 | BAC0304\|pcoB\|sp\|Q47453\|PCOB_ECOLX |
| 18828_chromosome | pcoC | *Phytobacter diazotrophicus* | Pd-PT1a | IMIABH_02040 | BAC0305\|pcoC\|sp\|Q47454\|PCOC_ECOLX | 100 | 126 | 0 | 0 | 1 | 126 | 1 | 126 | 1,04E-75 | 256 | 100 | BAC0305\|pcoC\|sp\|Q47454\|PCOC_ECOLX |
| 18828_chromosome | pcoD | *Phytobacter diazotrophicus* | Pd-PT1a | IMIABH_02041 | BAC0306\|pcoD\|sp\|Q47455\|PCOD_ECOLX | 99.676 | 309 | 1 | 0 | 1 | 309 | 1 | 309 | 0 | 611 | 100 | BAC0306\|pcoD\|sp\|Q47455\|PCOD_ECOLX |
| 18828_chromosome | pcoE | *Phytobacter diazotrophicus* | Pd-PT1a | IMIABH_02044 | BAC0307\|pcoE\|sp\|Q47459\|PCOE_ECOLX | 90.972 | 144 | 13 | 0 | 1 | 144 | 1 | 144 | 1.94e-83 | 237 | 100 | BAC0307\|pcoE\|sp\|Q47459\|PCOE_ECOLX |
| 18828_chromosome | pcoR | *Phytobacter diazotrophicus* | Pd-PT1a | IMIABH_02042 | BAC0308\|pcoR\|sp\|Q47456\|PCOR_ECOLX | 99.558 | 226 | 1 | 0 | 1 | 226 | 1 | 226 | 4.31e-167 | 455 | 100 | BAC0308\|pcoR\|sp\|Q47456\|PCOR_ECOLX |
| 18828_chromosome | pcoS | *Phytobacter diazotrophicus* | Pd-PT1a | IMIABH_02043 | BAC0309\|pcoS\|sp\|Q47457\|PCOS_ECOLX | 98.712 | 466 | 6 | 0 | 1 | 466 | 1 | 466 | 0 | 945 | 100 | BAC0309\|pcoS\|sp\|Q47457\|PCOS_ECOLX |
| 18828_chromosome | phoB | *Phytobacter diazotrophicus* | Pd-PT1a | IMIABH_02184 | BAC0530\|phoB\|tr\|C4X6T6\|C4X6T6_KLEPN | 90.991 | 222 | 20 | 0 | 1 | 222 | 15 | 236 | 3,26E-136 | 417 | 99 | BAC0530\|phoB\|tr\|C4X6T6\|C4X6T6_KLEPN |
| 18828_chromosome | phoR | *Phytobacter diazotrophicus* | Pd-PT1a | IMIABH_02183 | BAC0531\|phoR\|tr\|C4X6T5\|C4X6T5_KLEPN | 81.59 | 478 | 87 | 1 | 1 | 477 | 5 | 482 | 0 | 827 | 99 | BAC0531\|phoR\|tr\|C4X6T5\|C4X6T5_KLEPN |
| 18828_chromosome | pitA | *Phytobacter diazotrophicus* | Pd-PT1a | IMIABH_00269 | BAC0312\|pitA\|sp\|P0AFJ7\|PITA_ECOLI | 85.972 | 499 | 69 | 1 | 1 | 498 | 1 | 499 | 0 | 844 | 100 | BAC0312\|pitA\|sp\|P0AFJ7\|PITA_ECOLI |
| 18828_chromosome | pstA | *Phytobacter diazotrophicus* | Pd-PT1a | IMIABH_05692 | BAC0315\|pstA\|sp\|P07654\|PSTA_ECOLI | 91.525 | 295 | 25 | 0 | 1 | 295 | 1 | 295 | 0 | 544 | 100 | BAC0315\|pstA\|sp\|P07654\|PSTA_ECOLI |

| | | | | | | | | | | | | | | | | | | |
|---|---|---|---|---|---|---|---|---|---|---|---|---|---|---|---|---|---|---|
| 18828_chromosome | pstB | *Phytobacter diazotrophicus* | Pd-PT1a | | IMIABH_05693 | BAC0316\|pstB\|sp\|P0AAH0\|PSTB_ECOLI | 97.276 | 257 | 7 | 0 | 1 | 257 | 1 | 257 | 0 | 526 | 100 | BAC0316\|pstB\|sp\|P0AAH0\|PSTB_ECOLI |
| 18828_chromosome | pstC | *Phytobacter diazotrophicus* | Pd-PT1a | | IMIABH_05691 | BAC0317\|pstC\|sp\|P0AGH8\|PSTC_ECOLI | 94.984 | 319 | 16 | 0 | 1 | 319 | 1 | 319 | 0 | 594 | 100 | BAC0317\|pstC\|sp\|P0AGH8\|PSTC_ECOLI |
| 18828_chromosome | pstS | *Phytobacter diazotrophicus* | Pd-PT1a | | IMIABH_05690 | BAC0318\|pstS\|sp\|P0AG82\|PSTS_ECOLI | 87.861 | 346 | 42 | 0 | 1 | 346 | 1 | 346 | 0 | 602 | 100 | BAC0318\|pstS\|sp\|P0AG82\|PSTS_ECOLI |
| 18828_chromosome | rcnR/yohL | *Phytobacter diazotrophicus* | Pd-PT1a | | IMIABH_01343 | BAC0332\|rcnR/yohL\|sp\|P64530\|RCNR_ECO | 87.778 | 90 | 11 | 0 | 1 | 90 | 1 | 90 | 2,23E-39 | 161 | 100 | BAC0332\|rcnR/yohL\|sp\|P64530\|RCNR_ECOL |
| 18828_chromosome | robA | *Phytobacter diazotrophicus* | Pd-PT1a | | IMIABH_04936 | BAC0334\|robA\|sp\|P0ACI0\|ROB_ECOLI | 81.315 | 289 | 54 | 0 | 1 | 289 | 1 | 289 | 2,26E-164 | 494 | 100 | BAC0334\|robA\|sp\|P0ACI0\|ROB_ECOLI |
| 18828_chromosome | rpoS | *Phytobacter diazotrophicus* | Pd-PT1a | | IMIABH_01125 | BAC0335\|rpoS\|sp\|P35540\|RPOS_SHIFL | 98.788 | 330 | 4 | 0 | 1 | 330 | 1 | 330 | 0 | 652 | 100 | BAC0335\|rpoS\|sp\|P35540\|RPOS_SHIFL |
| 18828_chromosome | silA | *Phytobacter diazotrophicus* | Pd-PT1a | | IMIABH_02031 | BAC0341\|silA\|sp\|Q9ZHC9\|SILA_SALTM | 99.332 | 1048 | 7 | 0 | 1 | 1048 | 1 | 1048 | 0 | 2106 | 100 | BAC0341\|silA\|sp\|Q9ZHC9\|SILA_SALTM |
| 18828_chromosome | silB | *Phytobacter diazotrophicus* | Pd-PT1a | | IMIABH_02030 | BAC0342\|silB\|sp\|Q9ZHD0\|SILB_SALTM | 96.279 | 430 | 16 | 0 | 1 | 430 | 1 | 430 | 0 | 858 | 100 | BAC0342\|silB\|sp\|Q9ZHD0\|SILB_SALTM |
| 18828_chromosome | silC | *Phytobacter diazotrophicus* | Pd-PT1a | | IMIABH_02028 | BAC0343\|silC\|sp\|Q9ZHD2\|SILC_SALTM | 96.746 | 461 | 15 | 0 | 1 | 461 | 1 | 461 | 0 | 908 | 100 | BAC0343\|silC\|sp\|Q9ZHD2\|SILC_SALTM |
| 18828_chromosome | silE | *Phytobacter diazotrophicus* | Pd-PT1a | | IMIABH_02025 | BAC0344\|silE\|sp\|Q9Z4N3\|SILE_SALTM | 80.42 | 143 | 28 | 0 | 1 | 143 | 1 | 143 | 1.19e-84 | 239 | 100 | BAC0344\|silE\|sp\|Q9Z4N3\|SILE_SALTM |
| 18828_chromosome | silF | *Phytobacter diazotrophicus* | Pd-PT1a | | IMIABH_02029 | tr\|R4WBT7\|R4WBT7_KLEPN | 97.436 | 117 | 3 | 0 | 1 | 117 | 1 | 117 | 1.37e-82 | 232 | 100 | tr\|R4WBT7\|R4WBT7_KLEPN |
| 18828_chromosome | silP | *Phytobacter diazotrophicus* | Pd-PT1a | | IMIABH_02033 | BAC0346\|silP\|sp\|Q9ZHC7\|SILP_SALTM | 98.157 | 814 | 14 | 1 | 1 | 813 | 11 | 824 | 0 | 1625 | 100 | BAC0346\|silP\|sp\|Q9ZHC7\|SILP_SALTM |
| 18828_chromosome | silR | *Phytobacter diazotrophicus* | Pd-PT1a | | IMIABH_02027 | BAC0347\|silR\|sp\|Q9ZHD3\|SILR_SALTM | 92.982 | 228 | 14 | 2 | 1 | 226 | 1 | 228 | 1,07E-136 | 419 | 100 | BAC0347\|silR\|sp\|Q9ZHD3\|SILR_SALTM |
| 18828_chromosome | silS | *Phytobacter diazotrophicus* | Pd-PT1a | | IMIABH_02026 | BAC0348\|silS\|sp\|Q9ZHD4\|SILS_SALTM | 92.713 | 494 | 32 | 3 | 1 | 490 | 1 | 494 | 0 | 922 | 99 | BAC0348\|silS\|sp\|Q9ZHD4\|SILS_SALTM |
| 18828_chromosome | smdA | *Phytobacter diazotrophicus* | Pd-PT1a | | IMIABH_04481 | BAC0353\|smdA\|tr\|A7VN01\|A7VN01_SERMA | 81.261 | 587 | 110 | 0 | 1 | 587 | 1 | 587 | 0 | 951 | 100 | BAC0353\|smdA\|tr\|A7VN01\|A7VN01_SERMA |
| 18828_chromosome | sodA | *Phytobacter diazotrophicus* | Pd-PT1a | | IMIABH_05595 | BAC0368\|sodA\|sp\|P00448\|SODM_ECOLI | 97.087 | 206 | 6 | 0 | 1 | 206 | 1 | 206 | 1,32E-136 | 417 | 100 | BAC0368\|sodA\|sp\|P00448\|SODM_ECOLI |
| 18828_chromosome | sodB | *Phytobacter diazotrophicus* | Pd-PT1a | | IMIABH_02341 | BAC0707\|sodB\|sp\|P0AGD3\|SODF_ECOLI | 90.674 | 193 | 18 | 0 | 1 | 193 | 1 | 193 | 2,05E-117 | 367 | 100 | BAC0707\|sodB\|sp\|P0AGD3\|SODF_ECOLI |
| 18828_chromosome | soxR | *Phytobacter diazotrophicus* | Pd-PT1a | | IMIABH_05306 | BAC0370\|soxR\|sp\|P0ACS2\|SOXR_ECOLI | 88.816 | 152 | 17 | 0 | 1 | 152 | 1 | 152 | 7,89E-86 | 281 | 100 | BAC0370\|soxR\|sp\|P0ACS2\|SOXR_ECOLI |
| 18828_chromosome | soxS | *Phytobacter diazotrophicus* | Pd-PT1a | | IMIABH_05307 | BAC0371\|soxS\|sp\|P0A9E2\|SOXS_ECOLI | 90.476 | 105 | 10 | 0 | 1 | 105 | 1 | 105 | 3.8e-69 | 197 | 98 | BAC0371\|soxS\|sp\|P0A9E2\|SOXS_ECOLI |
| 18828_chromosome | sugE | *Phytobacter diazotrophicus* | Pd-PT1a | | IMIABH_05193 | BAC0378\|sugE\|sp\|P69937\|SUGE_ECOLI | 87.5 | 104 | 13 | 0 | 1 | 104 | 1 | 104 | 3.32e-59 | 172 | 99 | BAC0378\|sugE\|sp\|P69937\|SUGE_ECOLI |
| 18828_chromosome | tolC | *Phytobacter diazotrophicus* | Pd-PT1a | | IMIABH_00781 | BAC0393\|tolC\|sp\|P02930\|TOLC_ECOLI | 86.57 | 484 | 61 | 2 | 1 | 480 | 1 | 484 | 0 | 825 | 99 | BAC0393\|tolC\|sp\|P02930\|TOLC_ECOLI |
| 18828_chromosome | ychH | *Phytobacter diazotrophicus* | Pd-PT1a | | IMIABH_03041 | BAC0434\|ychH\|sp\|P0AB49\|YCHH_ECOLI | 88.043 | 92 | 10 | 1 | 1 | 91 | 1 | 92 | 9,57E-32 | 140 | 100 | BAC0434\|ychH\|sp\|P0AB49\|YCHH_ECOLI |
| 18828_chromosome | yieF | *Phytobacter diazotrophicus* | Pd-PT1a | | IMIABH_05700 | BAC0541\|yieF\|sp\|P0AGE6\|YIEF_ECOLI | 86.631 | 187 | 25 | 0 | 1 | 187 | 1 | 187 | 2.32e-122 | 338 | 99 | BAC0541\|yieF\|sp\|P0AGE6\|YIEF_ECOLI |
| 18828_chromosome | zntR/yhdM | *Phytobacter diazotrophicus* | Pd-PT1a | | IMIABH_00492 | BAC0462\|zntR/yhdM\|sp\|P0ACS5\|ZNTR_ECO | 86.861 | 137 | 18 | 0 | 1 | 137 | 1 | 137 | 9.85e-90 | 252 | 99 | BAC0462\|zntR/yhdM\|sp\|P0ACS5\|ZNTR_ECO |
| 18828_chromosome | znuB/yebI | *Phytobacter diazotrophicus* | Pd-PT1a | | IMIABH_03404 | BAC0464\|znuB/yebI\|sp\|P39832\|ZNUB_ECOL | 93.103 | 261 | 18 | 0 | 1 | 261 | 1 | 261 | 2,35E-158 | 476 | 100 | BAC0464\|znuB/yebI\|sp\|P39832\|ZNUB_ECOLI |
| 18828_chromosome | znuC/yebM | *Phytobacter diazotrophicus* | Pd-PT1a | | IMIABH_03403 | BAC0465\|znuC/yebM\|sp\|P0A9X1\|ZNUC_EC | 88 | 250 | 30 | 0 | 1 | 250 | 1 | 250 | 2,53E-148 | 450 | 99 | BAC0465\|znuC/yebM\|sp\|P0A9X1\|ZNUC_ECO |
| 18828_chromosome | zraR/hydH | *Phytobacter diazotrophicus* | Pd-PT1a | | IMIABH_05385 | BAC0467\|zraR/hydH\|sp\|P14375\|ZRAR_ECO | 83.296 | 443 | 72 | 1 | 1 | 443 | 1 | 441 | 0 | 745 | 100 | BAC0467\|zraR/hydH\|sp\|P14375\|ZRAR_ECOL |
| 18828_chromosome | zupT/ygiE | *Phytobacter diazotrophicus* | Pd-PT1a | | IMIABH_00777 | BAC0469\|zupT/ygiE\|sp\|P0A8H3\|ZUPT_ECO | 88.803 | 259 | 27 | 1 | 1 | 259 | 1 | 257 | 9,00E-142 | 431 | 100 | BAC0469\|zupT/ygiE\|sp\|P0A8H3\|ZUPT_ECOL |
| 18828_chromosome | zur/yjbK | *Phytobacter diazotrophicus* | Pd-PT1a | | IMIABH_05327 | BAC0470\|zur/yjbK\|sp\|P0AC51\|ZUR_ECOLI | 88.304 | 171 | 20 | 0 | 1 | 171 | 1 | 171 | 2.17e-114 | 317 | 100 | BAC0470\|zur/yjbK\|sp\|P0AC51\|ZUR_ECOLI |
| 18828_plasmid_1 | merA | *Phytobacter diazotrophicus* | Pd-PT1a | 1 | BDGNEB_0033 | sp\|P94702\|MERA_ENTAG | 99.465 | 561 | 3 | 0 | 1 | 561 | 1 | 561 | 0 | 1131 | 100 | sp\|P94702\|MERA_ENTAG |
| 18828_plasmid_1 | merC | *Phytobacter diazotrophicus* | Pd-PT1a | 1 | BDGNEB_0032 | BAC0664\|merC\|tr\|O66048\|O66048_PSEST | 80.142 | 141 | 28 | 0 | 1 | 141 | 1 | 141 | 2,01E-63 | 226 | 100 | BAC0664\|merC\|tr\|O66048\|O66048_PSEST |
| 18828_plasmid_1 | merD | *Phytobacter diazotrophicus* | Pd-PT1a | 1 | BDGNEB_0034 | sp\|P0A2Q7\|MERD_ENTAG | 100 | 121 | 0 | 0 | 1 | 121 | 1 | 121 | 1.72e-83 | 235 | 100 | sp\|P0A2Q7\|MERD_ENTAG |
| 18828_plasmid_1 | merE | *Phytobacter diazotrophicus* | Pd-PT1a | 1 | BDGNEB_0035 | BAC0672\|merE\|tr\|Q79BE4\|Q79BE4_PSEST | 96.154 | 78 | 3 | 0 | 1 | 78 | 1 | 78 | 2,00E-51 | 150 | 100 | BAC0672\|merE\|tr\|Q79BE4\|Q79BE4_PSEST |
| 18828_plasmid_1 | merP | *Phytobacter diazotrophicus* | Pd-PT1a | 1 | BDGNEB_0031 | sp\|P0A218\|MERP_ENTCL | 100 | 91 | 0 | 0 | 1 | 91 | 1 | 91 | 9,90E-49 | 182 | 100 | sp\|P0A218\|MERP_ENTCL |
| 18828_plasmid_1 | merR | *Phytobacter diazotrophicus* | Pd-PT1a | 1 | BDGNEB_0029 | BAC0689\|merR\|tr\|Q934S8\|Q934S8_THIFE | 88.742 | 151 | 17 | 0 | 1 | 151 | 1 | 151 | 1.76e-98 | 275 | 100 | BAC0689\|merR\|tr\|Q934S8\|Q934S8_THIFE |
| 18828_plasmid_1 | merT | *Phytobacter diazotrophicus* | Pd-PT1a | 1 | BDGNEB_0030 | sp\|P94700\|MERT_ENTAG | 100 | 120 | 0 | 0 | 2 | 121 | 7 | 126 | 2.75e-84 | 237 | 99 | sp\|P94700\|MERT_ENTAG |
| 18828_plasmid_1 | qacEdelta1 | *Phytobacter diazotrophicus* | Pd-PT1a | 1 | BDGNEB_0060 | BAC0323\|qacEdelta1\|tr\|Q7BQY4\|Q7BQY4_P | 100 | 115 | 0 | 0 | 1 | 115 | 1 | 115 | 2,07E-61 | 219 | 100 | BAC0323\|qacEdelta1\|tr\|Q7BQY4\|Q7BQY4_PS |
| 19131_plasmid_0 | merA | *Phytobacter diazotrophicus* | Pd-PT1 | 1 | FHFMLI_0115 | sp\|P94702\|MERA_ENTAG | 99.465 | 561 | 3 | 0 | 1 | 561 | 1 | 561 | 0 | 1131 | 100 | sp\|P94702\|MERA_ENTAG |
| 19131_plasmid_0 | merC | *Phytobacter diazotrophicus* | Pd-PT1 | 1 | FHFMLI_0114 | BAC0664\|merC\|tr\|O66048\|O66048_PSEST | 80.142 | 141 | 28 | 0 | 1 | 141 | 1 | 141 | 2,01E-63 | 226 | 100 | BAC0664\|merC\|tr\|O66048\|O66048_PSEST |
| 19131_plasmid_0 | merD | *Phytobacter diazotrophicus* | Pd-PT1 | 1 | FHFMLI_0116 | sp\|P0A2Q7\|MERD_ENTAG | 100 | 121 | 0 | 0 | 1 | 121 | 1 | 121 | 1.72e-83 | 235 | 100 | sp\|P0A2Q7\|MERD_ENTAG |
| 19131_plasmid_0 | merE | *Phytobacter diazotrophicus* | Pd-PT1 | 1 | FHFMLI_0117 | BAC0672\|merE\|tr\|Q79BE4\|Q79BE4_PSEST | 96.154 | 78 | 3 | 0 | 1 | 78 | 1 | 78 | 2,00E-51 | 150 | 100 | BAC0672\|merE\|tr\|Q79BE4\|Q79BE4_PSEST |
| 19131_plasmid_0 | merP | *Phytobacter diazotrophicus* | Pd-PT1 | 1 | FHFMLI_0113 | sp\|P0A218\|MERP_ENTCL | 100 | 91 | 0 | 0 | 1 | 91 | 1 | 91 | 9,90E-49 | 182 | 100 | sp\|P0A218\|MERP_ENTCL |
| 19131_plasmid_0 | merR | *Phytobacter diazotrophicus* | Pd-PT1 | 1 | FHFMLI_0111 | BAC0689\|merR\|tr\|Q934S8\|Q934S8_THIFE | 88.742 | 151 | 17 | 0 | 1 | 151 | 1 | 151 | 1.76e-98 | 275 | 100 | BAC0689\|merR\|tr\|Q934S8\|Q934S8_THIFE |
| 19131_plasmid_0 | merT | *Phytobacter diazotrophicus* | Pd-PT1 | 1 | FHFMLI_0112 | sp\|P94700\|MERT_ENTAG | 100 | 120 | 0 | 0 | 2 | 121 | 7 | 126 | 2.75e-84 | 237 | 99 | sp\|P94700\|MERT_ENTAG |
| 19131_chromosome | acrA | *Phytobacter diazotrophicus* | Pd-PT1 | | NHPIPJ_04072 | BAC0005\|acrA\|sp\|P0AE06\|ACRA_ECOLI | 84.171 | 398 | 62 | 1 | 1 | 398 | 1 | 397 | 0 | 642 | 100 | BAC0005\|acrA\|sp\|P0AE06\|ACRA_ECOLI |
| 19131_chromosome | acrB | *Phytobacter diazotrophicus* | Pd-PT1 | | NHPIPJ_04073 | BAC0006\|acrB\|sp\|P31224\|ACRB_ECOLI | 89.228 | 1049 | 113 | 0 | 1 | 1049 | 1 | 1049 | 0 | 1907 | 100 | BAC0006\|acrB\|sp\|P31224\|ACRB_ECOLI |
| 19131_chromosome | acrD | *Phytobacter diazotrophicus* | Pd-PT1 | | NHPIPJ_03664 | BAC0563\|acrD\|tr\|Q8ZN77\|Q8ZN77_SALTY | 90.725 | 1035 | 96 | 0 | 1 | 1035 | 1 | 1035 | 0 | 1945 | 99 | BAC0563\|acrD\|tr\|Q8ZN77\|Q8ZN77_SALTY |
| 19131_chromosome | actP/yjcG | *Phytobacter diazotrophicus* | Pd-PT1 | | NHPIPJ_04242 | BAC0564\|actP/yjcG\|sp\|P32705\|ACTP_ECOL | 90.71 | 549 | 51 | 0 | 1 | 549 | 1 | 549 | 0 | 1009 | 100 | BAC0564\|actP/yjcG\|sp\|P32705\|ACTP_ECOLI |
| 19131_chromosome | arsB | *Phytobacter diazotrophicus* | Pd-PT1 | | NHPIPJ_05329 | BAC0577\|arsB\|sp\|P74985\|ARSB_YEREN | 90.443 | 429 | 41 | 0 | 1 | 429 | 1 | 429 | 0 | 769 | 100 | BAC0577\|arsB\|sp\|P74985\|ARSB_YEREN |
| 19131_chromosome | arsC | *Phytobacter diazotrophicus* | Pd-PT1 | | NHPIPJ_01576 | BAC0584\|arsC\|sp\|O50595\|ARSC_ACIMA | 92.199 | 141 | 11 | 0 | 1 | 141 | 1 | 141 | 3,26E-80 | 269 | 100 | BAC0584\|arsC\|sp\|O50595\|ARSC_ACIMA |
| 19131_chromosome | arsC | *Phytobacter diazotrophicus* | Pd-PT1 | | NHPIPJ_05328 | BAC0584\|arsC\|sp\|O50595\|ARSC_ACIMA | 83.688 | 141 | 23 | 0 | 1 | 141 | 1 | 141 | 3,01E-75 | 256 | 100 | BAC0584\|arsC\|sp\|O50595\|ARSC_ACIMA |
| 19131_chromosome | arsH | *Phytobacter diazotrophicus* | Pd-PT1 | | NHPIPJ_05331 | BAC0034\|arsH\|tr\|E8PS81\|E8PS81_YERPE | 92.241 | 232 | 18 | 0 | 1 | 232 | 1 | 232 | 7,10E-150 | 450 | 100 | BAC0034\|arsH\|tr\|E8PS81\|E8PS81_YERPE |
| 19131_chromosome | arsR | *Phytobacter diazotrophicus* | Pd-PT1 | | NHPIPJ_05330 | BAC0588\|arsR\|tr\|P74986\|P74986_YEREN | 82.178 | 101 | 17 | 1 | 1 | 100 | 1 | 101 | 9.43e-59 | 172 | 94 | BAC0588\|arsR\|tr\|P74986\|P74986_YEREN |
| 19131_chromosome | baeR | *Phytobacter diazotrophicus* | Pd-PT1 | | NHPIPJ_04536 | BAC0039\|baeR\|sp\|P69228\|BAER_ECOLI | 93.75 | 240 | 15 | 0 | 1 | 240 | 1 | 240 | 7,63E-154 | 461 | 100 | BAC0039\|baeR\|sp\|P69228\|BAER_ECOLI |
| 19131_chromosome | bcr | *Phytobacter diazotrophicus* | Pd-PT1 | | NHPIPJ_01800 | BAC0041\|bcr\|sp\|P28246\|BCR_ECOLI | 85.859 | 396 | 56 | 0 | 1 | 396 | 1 | 396 | 0 | 662 | 99 | BAC0041\|bcr\|sp\|P28246\|BCR_ECOLI |
| 19131_chromosome | bhsA/ycfR/com | *Phytobacter diazotrophicus* | Pd-PT1 | | NHPIPJ_03953 | BAC0049\|bhsA/ycfR/comC\|sp\|P0AB40\|BHSA | 81.176 | 85 | 16 | 0 | 1 | 85 | 1 | 85 | 2,21E-31 | 141 | 100 | BAC0049\|bhsA/ycfR/comC\|sp\|P0AB40\|BHSA_ |
| 19131_chromosome | copA | *Phytobacter diazotrophicus* | Pd-PT1 | | NHPIPJ_03153 | BAC0725\|copA\|sp\|Q59385\|COPA_ECOLI | 85.252 | 834 | 122 | 1 | 1 | 833 | 1 | 834 | 0 | 1394 | 100 | BAC0725\|copA\|sp\|Q59385\|COPA_ECOLI |
| 19131_chromosome | corA | *Phytobacter diazotrophicus* | Pd-PT1 | | NHPIPJ_01692 | BAC0641\|corA\|sp\|P0A2R8\|CORA_SALTY | 95.253 | 316 | 15 | 0 | 1 | 316 | 1 | 316 | 0 | 616 | 100 | BAC0641\|corA\|sp\|P0A2R8\|CORA_SALTY |
| 19131_chromosome | corC | *Phytobacter diazotrophicus* | Pd-PT1 | | NHPIPJ_02770 | BAC0088\|corC\|sp\|P0A2L3\|CORC_SALTY | 93.836 | 292 | 17 | 1 | 1 | 291 | 1 | 292 | 0 | 529 | 100 | BAC0088\|corC\|sp\|P0A2L3\|CORC_SALTY |
| 19131_chromosome | corD | *Phytobacter diazotrophicus* | Pd-PT1 | | NHPIPJ_05066 | BAC0644\|corD\|sp\|Q56017\|APAG_SALTY | 84.8 | 125 | 19 | 0 | 1 | 125 | 1 | 125 | 2.34e-77 | 220 | 100 | BAC0644\|corD\|sp\|Q56017\|APAG_SALTY |
| 19131_chromosome | cpxA | *Phytobacter diazotrophicus* | Pd-PT1 | | NHPIPJ_02025 | BAC0532\|cpxA\|tr\|C4WZK5\|C4WZK5_KLEPN | 94.53 | 457 | 25 | 0 | 1 | 457 | 1 | 457 | 0 | 822 | 100 | BAC0532\|cpxA\|tr\|C4WZK5\|C4WZK5_KLEPN |
| 19131_chromosome | cpxR | *Phytobacter diazotrophicus* | Pd-PT1 | | NHPIPJ_02026 | BAC0533\|cpxR\|tr\|C4WZK6\|C4WZK6_KLEPN | 96.121 | 232 | 9 | 0 | 1 | 232 | 1 | 232 | 4.62e-155 | 425 | 100 | BAC0533\|cpxR\|tr\|C4WZK6\|C4WZK6_KLEPN |
| 19131_chromosome | cueR/ybbI | *Phytobacter diazotrophicus* | Pd-PT1 | | NHPIPJ_03111 | BAC0105\|cueR/ybbI\|sp\|P0A9G4\|CUER_ECO | 84.328 | 134 | 21 | 0 | 1 | 134 | 1 | 134 | 2.71e-86 | 243 | 97 | BAC0105\|cueR/ybbI\|sp\|P0A9G4\|CUER_ECOL |
| 19131_chromosome | cutA | *Phytobacter diazotrophicus* | Pd-PT1 | | NHPIPJ_04624 | BAC0113\|cutA\|sp\|P69488\|CUTA_ECOLI | 80.392 | 102 | 20 | 0 | 6 | 107 | 11 | 112 | 8.94e-61 | 177 | 95 | BAC0113\|cutA\|sp\|P69488\|CUTA_ECOLI |
| 19131_chromosome | cutE/lnt | *Phytobacter diazotrophicus* | Pd-PT1 | | NHPIPJ_02769 | BAC0115\|cutE/lnt\|sp\|P23930\|LNT_ECOLI | 83.398 | 512 | 85 | 0 | 1 | 512 | 1 | 512 | 0 | 882 | 100 | BAC0115\|cutE/lnt\|sp\|P23930\|LNT_ECOLI |
| 19131_chromosome | dsbA | *Phytobacter diazotrophicus* | Pd-PT1 | | NHPIPJ_01965 | BAC0136\|dsbA\|sp\|P0AEG4\|DSBA_ECOLI | 80.769 | 208 | 39 | 1 | 1 | 207 | 1 | 208 | 3,51E-114 | 360 | 100 | BAC0136\|dsbA\|sp\|P0AEG4\|DSBA_ECOLI |
| 19131_chromosome | dsbB | *Phytobacter diazotrophicus* | Pd-PT1 | | NHPIPJ_00511 | BAC0137\|dsbB\|sp\|P0A6M2\|DSBB_ECOLI | 82.955 | 176 | 30 | 0 | 1 | 176 | 1 | 176 | 1.18e-112 | 313 | 100 | BAC0137\|dsbB\|sp\|P0A6M2\|DSBB_ECOLI |
| 19131_chromosome | dsbC | *Phytobacter diazotrophicus* | Pd-PT1 | | NHPIPJ_02850 | BAC0138\|dsbC\|sp\|P0AEG6\|DSBC_ECOLI | 82.278 | 237 | 41 | 1 | 1 | 237 | 1 | 236 | 5,42E-135 | 412 | 100 | BAC0138\|dsbC\|sp\|P0AEG6\|DSBC_ECOLI |
| 19131_chromosome | emmdR | *Phytobacter diazotrophicus* | Pd-PT1 | | NHPIPJ_05536 | BAC0146\|emmdR\|tr\|D5CJ69\|D5CJ69_ENTC | 89.542 | 459 | 48 | 0 | 1 | 459 | 1 | 459 | 0 | 825 | 99 | BAC0146\|emmdR\|tr\|D5CJ69\|D5CJ69_ENTCC |
| 19131_chromosome | emrA | *Phytobacter diazotrophicus* | Pd-PT1 | | NHPIPJ_02995 | BAC0147\|emrA\|sp\|P27303\|EMRA_ECOLI | 83.077 | 390 | 66 | 0 | 1 | 390 | 1 | 390 | 0 | 659 | 100 | BAC0147\|emrA\|sp\|P27303\|EMRA_ECOLI |
| 19131_chromosome | emrB | *Phytobacter diazotrophicus* | Pd-PT1 | | NHPIPJ_02996 | BAC0148\|emrB\|sp\|P0AEJ0\|EMRB_ECOLI | 94.024 | 502 | 30 | 0 | 1 | 502 | 1 | 502 | 0 | 939 | 98 | BAC0148\|emrB\|sp\|P0AEJ0\|EMRB_ECOLI |
| 19131_chromosome | emrD | *Phytobacter diazotrophicus* | Pd-PT1 | | NHPIPJ_03585 | BAC0149\|emrD\|sp\|P31442\|EMRD_ECOLI | 82.308 | 390 | 69 | 0 | 1 | 390 | 1 | 390 | 0 | 566 | 94 | BAC0149\|emrD\|sp\|P31442\|EMRD_ECOLI |
| 19131_chromosome | emrR | *Phytobacter diazotrophicus* | Pd-PT1 | | NHPIPJ_02994 | BAC0559\|emrR\|sp\|P0ACR9\|MPRA_ECOLI | 91.429 | 175 | 15 | 0 | 1 | 175 | 1 | 175 | 1,52E-105 | 335 | 99 | BAC0559\|emrR\|sp\|P0ACR9\|MPRA_ECOLI |
| 19131_chromosome | fabI | *Phytobacter diazotrophicus* | Pd-PT1 | | NHPIPJ_00440 | BAC0156\|fabI\|sp\|P0AEK4\|FABI_ECOLI | 93.893 | 262 | 16 | 0 | 1 | 262 | 1 | 262 | 0 | 510 | 100 | BAC0156\|fabI\|sp\|P0AEK4\|FABI_ECOLI |
| 19131_chromosome | fieF/yiip | *Phytobacter diazotrophicus* | Pd-PT1 | | NHPIPJ_02028 | BAC0167\|fieF/yiip\|sp\|P69380\|FIEF_ECOLI | 88.356 | 292 | 34 | 0 | 1 | 292 | 1 | 292 | 0 | 516 | 99 | BAC0167\|fieF/yiip\|sp\|P69380\|FIEF_ECOLI |
| 19131_chromosome | glpF | *Phytobacter diazotrophicus* | Pd-PT1 | | NHPIPJ_02041 | BAC0181\|glpF\|sp\|P0AER0\|GLPF_ECOLI | 89.362 | 282 | 29 | 1 | 1 | 282 | 1 | 281 | 0 | 515 | 100 | BAC0181\|glpF\|sp\|P0AER0\|GLPF_ECOLI |
| 19131_chromosome | ibpA | *Phytobacter diazotrophicus* | Pd-PT1 | | NHPIPJ_03595 | BAC0194\|ibpA\|sp\|P0C054\|IBPA_ECOLI | 94.161 | 137 | 8 | 0 | 1 | 137 | 1 | 137 | 9,34E-80 | 265 | 100 | BAC0194\|ibpA\|sp\|P0C054\|IBPA_ECOLI |
| 19131_chromosome | ibpB | *Phytobacter diazotrophicus* | Pd-PT1 | | NHPIPJ_03594 | BAC0195\|ibpB\|sp\|P0C058\|IBPB_ECOLI | 80.986 | 142 | 27 | 0 | 1 | 142 | 1 | 142 | 2,54E-70 | 244 | 100 | BAC0195\|ibpB\|sp\|P0C058\|IBPB_ECOLI |
| 19131_chromosome | iclR | *Phytobacter diazotrophicus* | Pd-PT1 | | NHPIPJ_01102 | BAC0196\|iclR\|sp\|P16528\|ICLR_ECOLI | 87.591 | 274 | 34 | 0 | 1 | 274 | 1 | 274 | 0 | 497 | 99 | BAC0196\|iclR\|sp\|P16528\|ICLR_ECOLI |
| 19131_chromosome | kexD | *Phytobacter diazotrophicus* | Pd-PT1 | | NHPIPJ_03506 | BAC0492\|kexD\|tr\|A6TA71\|A6TA71_KLEP7 | 85.921 | 1037 | 146 | 0 | 1 | 1037 | 1 | 1037 | 0 | 1835 | 99 | BAC0492\|kexD\|tr\|A6TA71\|A6TA71_KLEP7 |
| 19131_chromosome | kpnE | *Phytobacter diazotrophicus* | Pd-PT1 | | NHPIPJ_01596 | BAC0476\|kpnE\|tr\|C4X7Z3\|C4X7Z3_KLEPN | 81.667 | 120 | 22 | 0 | 1 | 120 | 1 | 120 | 1.63e-65 | 189 | 100 | BAC0476\|kpnE\|tr\|C4X7Z3\|C4X7Z3_KLEPN |
| 19131_chromosome | kpnF | *Phytobacter diazotrophicus* | Pd-PT1 | | NHPIPJ_01597 | BAC0477\|kpnF\|tr\|C4X7Z4\|C4X7Z4_KLEPN | 83.486 | 109 | 18 | 0 | 1 | 109 | 1 | 109 | 6.4e-63 | 182 | 100 | BAC0477\|kpnF\|tr\|C4X7Z4\|C4X7Z4_KLEPN |
| 19131_chromosome | kpnO | *Phytobacter diazotrophicus* | Pd-PT1 | | NHPIPJ_01819 | BAC0529\|kpnO\|tr\|C4XBC3\|C4XBC3_KLEPN | 82.4 | 375 | 54 | 3 | 1 | 373 | 1 | 365 | 0 | 606 | 100 | BAC0529\|kpnO\|tr\|C4XBC3\|C4XBC3_KLEPN |
| 19131_chromosome | marA | *Phytobacter diazotrophicus* | Pd-PT1 | | NHPIPJ_05441 | BAC0560\|marA\|sp\|P0ACH5\|MARA_ECOLI | 92.126 | 127 | 10 | 0 | 1 | 127 | 1 | 127 | 2,63E-71 | 245 | 100 | BAC0560\|marA\|sp\|P0ACH5\|MARA_ECOLI |
| 19131_chromosome | marR | *Phytobacter diazotrophicus* | Pd-PT1 | | NHPIPJ_05442 | BAC0561\|marR\|sp\|P27245\|MARR_ECOLI | 86.806 | 144 | 19 | 0 | 11 | 154 | 1 | 144 | 7.24e-94 | 263 | 94 | BAC0561\|marR\|sp\|P27245\|MARR_ECOLI |
| 19131_chromosome | mdfA/cmr | *Phytobacter diazotrophicus* | Pd-PT1 | | NHPIPJ_04355 | BAC0208\|mdfA/cmr\|sp\|P0AEY8\|MDFA_ECO | 87.286 | 409 | 52 | 0 | 1 | 409 | 1 | 409 | 0 | 716 | 99 | BAC0208\|mdfA/cmr\|sp\|P0AEY8\|MDFA_ECOL |
| 19131_chromosome | mdtB/yegN | *Phytobacter diazotrophicus* | Pd-PT1 | | NHPIPJ_04532 | BAC0211\|mdtB/yegN\|sp\|P76398\|MDTB_ECO | 90.192 | 1040 | 102 | 0 | 1 | 1040 | 1 | 1040 | 0 | 1837 | 100 | BAC0211\|mdtB/yegN\|sp\|P76398\|MDTB_ECOL |
| 19131_chromosome | mdtC/yegO | *Phytobacter diazotrophicus* | Pd-PT1 | | NHPIPJ_04533 | BAC0212\|mdtC/yegO\|sp\|P76399\|MDTC_ECO | 89.561 | 1025 | 107 | 0 | 1 | 1025 | 1 | 1025 | 0 | 1819 | 100 | BAC0212\|mdtC/yegO\|sp\|P76399\|MDTC_ECO |
| 19131_chromosome | mdtG/yceE | *Phytobacter diazotrophicus* | Pd-PT1 | | NHPIPJ_04016 | BAC0215\|mdtG/yceE\|sp\|P25744\|MDTG_ECO | 83.168 | 404 | 68 | 0 | 2 | 405 | 5 | 408 | 0 | 660 | 99 | BAC0215\|mdtG/yceE\|sp\|P25744\|MDTG_ECO |
| 19131_chromosome | mdtK/ydhE | *Phytobacter diazotrophicus* | Pd-PT1 | | NHPIPJ_03404 | BAC0218\|mdtK/ydhE\|sp\|P37340\|MDTK_ECO | 89.278 | 457 | 49 | 0 | 1 | 457 | 1 | 457 | 0 | 814 | 100 | BAC0218\|mdtK/ydhE\|sp\|P37340\|MDTK_ECOL |
| 19131_chromosome | mgtA | *Phytobacter diazotrophicus* | Pd-PT1 | | NHPIPJ_02679 | BAC0087\|mgtA\|sp\|P0ABB8\|ATMA_ECOLI | 85.128 | 901 | 131 | 1 | 1 | 901 | 1 | 898 | 0 | 1600 | 100 | BAC0087\|mgtA\|sp\|P0ABB8\|ATMA_ECOLI |

| | | | | | | | | | | | | | | | | | | |
|---|---|---|---|---|---|---|---|---|---|---|---|---|---|---|---|---|---|---|
| 19131_chromosome | mntH/yfeP | *Phytobacter diazotrophicus* | Pd-PT1 | | NHPIPJ_01650 | BAC0251\|mntH/yfeP\|sp\|P0A769\|MNTH_ECO | 90.291 | 412 | 40 | 0 | 1 | 412 | 1 | 412 | 0 | 731 | 100 | BAC0251\|mntH/yfeP\|sp\|P0A769\|MNTH_ECOL |
| 19131_chromosome | mntP/yebN | *Phytobacter diazotrophicus* | Pd-PT1 | | NHPIPJ_02585 | BAC0252\|mntP/yebN\|sp\|P76264\|MNTP_ECO | 82.796 | 186 | 32 | 0 | 1 | 186 | 1 | 186 | 2.72e-113 | 316 | 99 | BAC0252\|mntP/yebN\|sp\|P76264\|MNTP_ECO |
| 19131_chromosome | mntR | *Phytobacter diazotrophicus* | Pd-PT1 | | NHPIPJ_00103 | BAC0253\|mntR\|sp\|P0A9F1\|MNTR_ECOLI | 89.542 | 153 | 15 | 1 | 1 | 152 | 1 | 153 | 6,73E-81 | 269 | 97 | BAC0253\|mntR\|sp\|P0A9F1\|MNTR_ECOLI |
| 19131_chromosome | modA | *Phytobacter diazotrophicus* | Pd-PT1 | | NHPIPJ_00045 | BAC0609\|modA\|sp\|P37329\|MODA_ECOLI | 83.529 | 255 | 42 | 0 | 1 | 255 | 1 | 255 | 6.3e-160 | 439 | 99 | BAC0609\|modA\|sp\|P37329\|MODA_ECOLI |
| 19131_chromosome | modB | *Phytobacter diazotrophicus* | Pd-PT1 | | NHPIPJ_00046 | BAC0610\|modB\|sp\|P0AF01\|MODB_ECOLI | 91.703 | 229 | 19 | 0 | 1 | 229 | 1 | 229 | 1.23e-140 | 388 | 100 | BAC0610\|modB\|sp\|P0AF01\|MODB_ECOLI |
| 19131_chromosome | modC | *Phytobacter diazotrophicus* | Pd-PT1 | | NHPIPJ_00047 | BAC0611\|modC\|sp\|P09833\|MODC_ECOLI | 85.795 | 352 | 50 | 0 | 1 | 352 | 1 | 352 | 0 | 583 | 100 | BAC0611\|modC\|sp\|P09833\|MODC_ECOLI |
| 19131_chromosome | modE | *Phytobacter diazotrophicus* | Pd-PT1 | | NHPIPJ_00042 | BAC0608\|modE\|sp\|P0A9G8\|MODE_ECOLI | 82.061 | 262 | 47 | 0 | 1 | 262 | 1 | 262 | 1.69e-141 | 393 | 100 | BAC0608\|modE\|sp\|P0A9G8\|MODE_ECOLI |
| 19131_chromosome | nfsA | *Phytobacter diazotrophicus* | Pd-PT1 | | NHPIPJ_04339 | BAC0540\|nfsA\|sp\|P17117\|NFSA_ECOLI | 81.667 | 240 | 44 | 0 | 1 | 240 | 1 | 240 | 3,13E-128 | 398 | 100 | BAC0540\|nfsA\|sp\|P17117\|NFSA_ECOLI |
| 19131_chromosome | nikA | *Phytobacter diazotrophicus* | Pd-PT1 | | NHPIPJ_00707 | BAC0270\|nikA\|sp\|P33590\|NIKA_ECOLI | 80.88 | 523 | 100 | 0 | 1 | 523 | 2 | 524 | 0 | 899 | 100 | BAC0270\|nikA\|sp\|P33590\|NIKA_ECOLI |
| 19131_chromosome | nikB | *Phytobacter diazotrophicus* | Pd-PT1 | | NHPIPJ_00706 | BAC0271\|nikB\|sp\|P33591\|NIKB_ECOLI | 84.076 | 314 | 50 | 0 | 1 | 314 | 1 | 314 | 0 | 548 | 100 | BAC0271\|nikB\|sp\|P33591\|NIKB_ECOLI |
| 19131_chromosome | nikC | *Phytobacter diazotrophicus* | Pd-PT1 | | NHPIPJ_00705 | BAC0272\|nikC\|sp\|P0AFA9\|NIKC_ECOLI | 84.477 | 277 | 43 | 0 | 1 | 277 | 1 | 277 | 5.59e-163 | 449 | 100 | BAC0272\|nikC\|sp\|P0AFA9\|NIKC_ECOLI |
| 19131_chromosome | nikR | *Phytobacter diazotrophicus* | Pd-PT1 | | NHPIPJ_00702 | BAC0275\|nikR\|sp\|P0A6Z6\|NIKR_ECOLI | 81.818 | 132 | 24 | 0 | 1 | 132 | 1 | 132 | 2.55e-68 | 198 | 89 | BAC0275\|nikR\|sp\|P0A6Z6\|NIKR_ECOLI |
| 19131_chromosome | oqxA | *Phytobacter diazotrophicus* | Pd-PT1 | | NHPIPJ_04967 | BAC0294\|oqxA\|tr\|Q69HW3\|Q69HW3_ECOL | 90.537 | 391 | 37 | 0 | 1 | 391 | 1 | 391 | 0 | 684 | 100 | BAC0294\|oqxA\|tr\|Q69HW3\|Q69HW3_ECOLX |
| 19131_chromosome | oqxB | *Phytobacter diazotrophicus* | Pd-PT1 | | NHPIPJ_04966 | BAC0295\|oqxB\|tr\|Q69HW2\|Q69HW2_ECOL | 96.952 | 1050 | 32 | 0 | 1 | 1050 | 1 | 1050 | 0 | 2056 | 100 | BAC0295\|oqxB\|tr\|Q69HW2\|Q69HW2_ECOLX |
| 19131_chromosome | ostA/lptD | *Phytobacter diazotrophicus* | Pd-PT1 | | NHPIPJ_05070 | BAC0296\|ostA/lptD\|sp\|P31554\|LPTD_ECOLI | 82.398 | 784 | 134 | 3 | 9 | 788 | 1 | 784 | 0 | 1366 | 99 | BAC0296\|ostA/lptD\|sp\|P31554\|LPTD_ECOLI |
| 19131_chromosome | oxyRkp | *Phytobacter diazotrophicus* | Pd-PT1 | | NHPIPJ_02077 | BAC0536\|oxyRkp\|tr\|C4WZN6\|C4WZN6_KLE | 97.705 | 305 | 7 | 0 | 1 | 305 | 1 | 305 | 0 | 611 | 100 | BAC0536\|oxyRkp\|tr\|C4WZN6\|C4WZN6_KLEP |
| 19131_chromosome | pcoA | *Phytobacter diazotrophicus* | Pd-PT1 | | NHPIPJ_00140 | BAC0303\|pcoA\|sp\|Q47452\|PCOA_ECOLX | 100 | 605 | 0 | 0 | 1 | 605 | 1 | 605 | 0 | 1255 | 100 | BAC0303\|pcoA\|sp\|Q47452\|PCOA_ECOLX |
| 19131_chromosome | pcoB | *Phytobacter diazotrophicus* | Pd-PT1 | | NHPIPJ_00139 | BAC0304\|pcoB\|sp\|Q47453\|PCOB_ECOLX | 100 | 296 | 0 | 0 | 3 | 298 | 1 | 296 | 0 | 609 | 99 | BAC0304\|pcoB\|sp\|Q47453\|PCOB_ECOLX |
| 19131_chromosome | pcoC | *Phytobacter diazotrophicus* | Pd-PT1 | | NHPIPJ_00138 | BAC0305\|pcoC\|sp\|Q47454\|PCOC_ECOLX | 100 | 126 | 0 | 0 | 1 | 126 | 1 | 126 | 1,04E-75 | 256 | 100 | BAC0305\|pcoC\|sp\|Q47454\|PCOC_ECOLX |
| 19131_chromosome | pcoD | *Phytobacter diazotrophicus* | Pd-PT1 | | NHPIPJ_00137 | BAC0306\|pcoD\|sp\|Q47455\|PCOD_ECOLX | 99.676 | 309 | 1 | 0 | 1 | 309 | 1 | 309 | 0 | 611 | 100 | BAC0306\|pcoD\|sp\|Q47455\|PCOD_ECOLX |
| 19131_chromosome | pcoE | *Phytobacter diazotrophicus* | Pd-PT1 | | NHPIPJ_00134 | BAC0307\|pcoE\|sp\|Q47459\|PCOE_ECOLX | 90.972 | 144 | 13 | 0 | 1 | 144 | 1 | 144 | 1.94e-83 | 237 | 100 | BAC0307\|pcoE\|sp\|Q47459\|PCOE_ECOLX |
| 19131_chromosome | pcoR | *Phytobacter diazotrophicus* | Pd-PT1 | | NHPIPJ_00136 | BAC0308\|pcoR\|sp\|Q47456\|PCOR_ECOLX | 99.558 | 226 | 1 | 0 | 1 | 226 | 1 | 226 | 4.31e-167 | 455 | 100 | BAC0308\|pcoR\|sp\|Q47456\|PCOR_ECOLX |
| 19131_chromosome | pcoS | *Phytobacter diazotrophicus* | Pd-PT1 | | NHPIPJ_00135 | BAC0309\|pcoS\|sp\|Q47457\|PCOS_ECOLX | 98.712 | 466 | 6 | 0 | 1 | 466 | 1 | 466 | 0 | 945 | 100 | BAC0309\|pcoS\|sp\|Q47457\|PCOS_ECOLX |
| 19131_chromosome | phoB | *Phytobacter diazotrophicus* | Pd-PT1 | | NHPIPJ_03935 | BAC0530\|phoB\|tr\|C4X6T6\|C4X6T6_KLEPN | 90.991 | 222 | 20 | 0 | 1 | 222 | 15 | 236 | 3,26E-136 | 417 | 99 | BAC0530\|phoB\|tr\|C4X6T6\|C4X6T6_KLEPN |
| 19131_chromosome | phoR | *Phytobacter diazotrophicus* | Pd-PT1 | | NHPIPJ_03936 | BAC0531\|phoR\|tr\|C4X6T5\|C4X6T5_KLEPN | 81.59 | 478 | 87 | 1 | 1 | 477 | 5 | 482 | 0 | 827 | 99 | BAC0531\|phoR\|tr\|C4X6T5\|C4X6T5_KLEPN |
| 19131_chromosome | pitA | *Phytobacter diazotrophicus* | Pd-PT1 | | NHPIPJ_00629 | BAC0312\|pitA\|sp\|P0AFJ7\|PITA_ECOLI | 85.972 | 499 | 69 | 1 | 1 | 498 | 1 | 499 | 0 | 844 | 100 | BAC0312\|pitA\|sp\|P0AFJ7\|PITA_ECOLI |
| 19131_chromosome | pstA | *Phytobacter diazotrophicus* | Pd-PT1 | | NHPIPJ_03625 | BAC0315\|pstA\|sp\|P07654\|PSTA_ECOLI | 91.525 | 295 | 25 | 0 | 1 | 295 | 1 | 295 | 0 | 544 | 100 | BAC0315\|pstA\|sp\|P07654\|PSTA_ECOLI |
| 19131_chromosome | pstB | *Phytobacter diazotrophicus* | Pd-PT1 | | NHPIPJ_03624 | BAC0316\|pstB\|sp\|P0AAH0\|PSTB_ECOLI | 97.276 | 257 | 7 | 0 | 1 | 257 | 1 | 257 | 0 | 526 | 100 | BAC0316\|pstB\|sp\|P0AAH0\|PSTB_ECOLI |
| 19131_chromosome | pstC | *Phytobacter diazotrophicus* | Pd-PT1 | | NHPIPJ_03626 | BAC0317\|pstC\|sp\|P0AGH8\|PSTC_ECOLI | 94.984 | 319 | 16 | 0 | 1 | 319 | 1 | 319 | 0 | 594 | 100 | BAC0317\|pstC\|sp\|P0AGH8\|PSTC_ECOLI |
| 19131_chromosome | pstS | *Phytobacter diazotrophicus* | Pd-PT1 | | NHPIPJ_03627 | BAC0318\|pstS\|sp\|P0AG82\|PSTS_ECOLI | 87.861 | 346 | 42 | 0 | 1 | 346 | 1 | 346 | 0 | 602 | 100 | BAC0318\|pstS\|sp\|P0AG82\|PSTS_ECOLI |
| 19131_chromosome | rcnR/yohL | *Phytobacter diazotrophicus* | Pd-PT1 | | NHPIPJ_03774 | BAC0332\|rcnR/yohL\|sp\|P64530\|RCNR_ECO | 87.778 | 90 | 11 | 0 | 1 | 90 | 1 | 90 | 2,23E-39 | 161 | 100 | BAC0332\|rcnR/yohL\|sp\|P64530\|RCNR_ECOL |
| 19131_chromosome | robA | *Phytobacter diazotrophicus* | Pd-PT1 | | NHPIPJ_05002 | BAC0334\|robA\|sp\|P0ACI0\|ROB_ECOLI | 81.315 | 289 | 54 | 0 | 1 | 289 | 1 | 289 | 2,26E-164 | 494 | 100 | BAC0334\|robA\|sp\|P0ACI0\|ROB_ECOLI |
| 19131_chromosome | rpoS | *Phytobacter diazotrophicus* | Pd-PT1 | | NHPIPJ_00810 | BAC0335\|rpoS\|sp\|P35540\|RPOS_SHIFL | 98.788 | 330 | 4 | 0 | 1 | 330 | 1 | 330 | 0 | 652 | 100 | BAC0335\|rpoS\|sp\|P35540\|RPOS_SHIFL |
| 19131_chromosome | silA | *Phytobacter diazotrophicus* | Pd-PT1 | | NHPIPJ_00147 | BAC0341\|silA\|sp\|Q9ZHC9\|SILA_SALTM | 99.332 | 1048 | 7 | 0 | 1 | 1048 | 1 | 1048 | 0 | 2106 | 100 | BAC0341\|silA\|sp\|Q9ZHC9\|SILA_SALTM |
| 19131_chromosome | silB | *Phytobacter diazotrophicus* | Pd-PT1 | | NHPIPJ_00148 | BAC0342\|silB\|sp\|Q9ZHD0\|SILB_SALTM | 96.279 | 430 | 16 | 0 | 1 | 430 | 1 | 430 | 0 | 858 | 100 | BAC0342\|silB\|sp\|Q9ZHD0\|SILB_SALTM |
| 19131_chromosome | silC | *Phytobacter diazotrophicus* | Pd-PT1 | | NHPIPJ_00150 | BAC0343\|silC\|sp\|Q9ZHD2\|SILC_SALTM | 96.746 | 461 | 15 | 0 | 1 | 461 | 1 | 461 | 0 | 908 | 100 | BAC0343\|silC\|sp\|Q9ZHD2\|SILC_SALTM |
| 19131_chromosome | silE | *Phytobacter diazotrophicus* | Pd-PT1 | | NHPIPJ_00153 | BAC0344\|silE\|sp\|Q9Z4N3\|SILE_SALTM | 80.42 | 143 | 28 | 0 | 1 | 143 | 1 | 143 | 1.19e-84 | 239 | 100 | BAC0344\|silE\|sp\|Q9Z4N3\|SILE_SALTM |
| 19131_chromosome | silF | *Phytobacter diazotrophicus* | Pd-PT1 | | NHPIPJ_00149 | tr\|R4WBT7\|R4WBT7_KLEPN | 97.436 | 117 | 3 | 0 | 1 | 117 | 1 | 117 | 1.37e-82 | 232 | 100 | tr\|R4WBT7\|R4WBT7_KLEPN |
| 19131_chromosome | silP | *Phytobacter diazotrophicus* | Pd-PT1 | | NHPIPJ_00145 | BAC0346\|silP\|sp\|Q9ZHC7\|SILP_SALTM | 98.157 | 814 | 14 | 1 | 1 | 813 | 11 | 824 | 0 | 1625 | 100 | BAC0346\|silP\|sp\|Q9ZHC7\|SILP_SALTM |
| 19131_chromosome | silR | *Phytobacter diazotrophicus* | Pd-PT1 | | NHPIPJ_00151 | BAC0347\|silR\|sp\|Q9ZHD3\|SILR_SALTM | 92.982 | 228 | 14 | 2 | 1 | 226 | 1 | 228 | 1,07E-136 | 419 | 100 | BAC0347\|silR\|sp\|Q9ZHD3\|SILR_SALTM |
| 19131_chromosome | silS | *Phytobacter diazotrophicus* | Pd-PT1 | | NHPIPJ_00152 | BAC0348\|silS\|sp\|Q9ZHD4\|SILS_SALTM | 92.713 | 494 | 32 | 3 | 1 | 490 | 1 | 494 | 0 | 922 | 99 | BAC0348\|silS\|sp\|Q9ZHD4\|SILS_SALTM |
| 19131_chromosome | smdA | *Phytobacter diazotrophicus* | Pd-PT1 | | NHPIPJ_04104 | BAC0353\|smdA\|tr\|A7VN01\|A7VN01_SERMA | 81.261 | 587 | 110 | 0 | 1 | 587 | 1 | 587 | 0 | 951 | 100 | BAC0353\|smdA\|tr\|A7VN01\|A7VN01_SERMA |
| 19131_chromosome | sodA | *Phytobacter diazotrophicus* | Pd-PT1 | | NHPIPJ_02021 | BAC0368\|sodA\|sp\|P00448\|SODM_ECOLI | 97.087 | 206 | 6 | 0 | 1 | 206 | 1 | 206 | 1,32E-136 | 417 | 100 | BAC0368\|sodA\|sp\|P00448\|SODM_ECOLI |
| 19131_chromosome | sodB | *Phytobacter diazotrophicus* | Pd-PT1 | | NHPIPJ_03415 | BAC0707\|sodB\|sp\|P0AGD3\|SODF_ECOLI | 90.674 | 193 | 18 | 0 | 1 | 193 | 1 | 193 | 2,05E-117 | 367 | 100 | BAC0707\|sodB\|sp\|P0AGD3\|SODF_ECOLI |
| 19131_chromosome | soxR | *Phytobacter diazotrophicus* | Pd-PT1 | | NHPIPJ_04232 | BAC0370\|soxR\|sp\|P0ACS2\|SOXR_ECOLI | 88.816 | 152 | 17 | 0 | 1 | 152 | 1 | 152 | 7,89E-86 | 281 | 100 | BAC0370\|soxR\|sp\|P0ACS2\|SOXR_ECOLI |
| 19131_chromosome | soxS | *Phytobacter diazotrophicus* | Pd-PT1 | | NHPIPJ_04231 | BAC0371\|soxS\|sp\|P0A9E2\|SOXS_ECOLI | 90.476 | 105 | 10 | 0 | 1 | 105 | 1 | 105 | 3.8e-69 | 197 | 98 | BAC0371\|soxS\|sp\|P0A9E2\|SOXS_ECOLI |
| 19131_chromosome | sugE | *Phytobacter diazotrophicus* | Pd-PT1 | | NHPIPJ_04609 | BAC0378\|sugE\|sp\|P69937\|SUGE_ECOLI | 87.5 | 104 | 13 | 0 | 1 | 104 | 1 | 104 | 3.32e-59 | 172 | 99 | BAC0378\|sugE\|sp\|P69937\|SUGE_ECOLI |
| 19131_chromosome | tolC | *Phytobacter diazotrophicus* | Pd-PT1 | | NHPIPJ_02258 | BAC0393\|tolC\|sp\|P02930\|TOLC_ECOLI | 86.57 | 484 | 61 | 2 | 1 | 480 | 1 | 484 | 0 | 825 | 99 | BAC0393\|tolC\|sp\|P02930\|TOLC_ECOLI |
| 19131_chromosome | ychH | *Phytobacter diazotrophicus* | Pd-PT1 | | NHPIPJ_05335 | BAC0434\|ychH\|sp\|P0AB49\|YCHH_ECOLI | 88.043 | 92 | 10 | 1 | 1 | 91 | 1 | 92 | 9,57E-32 | 140 | 100 | BAC0434\|ychH\|sp\|P0AB49\|YCHH_ECOLI |
| 19131_chromosome | yieF | *Phytobacter diazotrophicus* | Pd-PT1 | | NHPIPJ_03617 | BAC0541\|yieF\|sp\|P0AGE6\|YIEF_ECOLI | 86.631 | 187 | 25 | 0 | 1 | 187 | 1 | 187 | 2.32e-122 | 338 | 99 | BAC0541\|yieF\|sp\|P0AGE6\|YIEF_ECOLI |
| 19131_chromosome | zntR/yhdM | *Phytobacter diazotrophicus* | Pd-PT1 | | NHPIPJ_00899 | BAC0462\|zntR/yhdM\|sp\|P0ACS5\|ZNTR_ECO | 86.861 | 137 | 18 | 0 | 1 | 137 | 1 | 137 | 9.85e-90 | 252 | 99 | BAC0462\|zntR/yhdM\|sp\|P0ACS5\|ZNTR_ECO |
| 19131_chromosome | znuB/yebI | *Phytobacter diazotrophicus* | Pd-PT1 | | NHPIPJ_02540 | BAC0464\|znuB/yebI\|sp\|P39832\|ZNUB_ECOL | 93.103 | 261 | 18 | 0 | 1 | 261 | 1 | 261 | 2,35E-158 | 476 | 100 | BAC0464\|znuB/yebI\|sp\|P39832\|ZNUB_ECOLI |
| 19131_chromosome | znuC/yebM | *Phytobacter diazotrophicus* | Pd-PT1 | | NHPIPJ_02541 | BAC0465\|znuC/yebM\|sp\|P0A9X1\|ZNUC_EC | 88 | 250 | 30 | 0 | 1 | 250 | 1 | 250 | 2,53E-148 | 450 | 99 | BAC0465\|znuC/yebM\|sp\|P0A9X1\|ZNUC_ECO |
| 19131_chromosome | zraR/hydH | *Phytobacter diazotrophicus* | Pd-PT1 | | NHPIPJ_00778 | BAC0467\|zraR/hydH\|sp\|P14375\|ZRAR_ECO | 83.296 | 443 | 72 | 1 | 1 | 443 | 1 | 441 | 0 | 745 | 100 | BAC0467\|zraR/hydH\|sp\|P14375\|ZRAR_ECOL |
| 19131_chromosome | zupT/ygiE | *Phytobacter diazotrophicus* | Pd-PT1 | | NHPIPJ_02254 | BAC0469\|zupT/ygiE\|sp\|P0A8H3\|ZUPT_ECO | 88.803 | 259 | 27 | 1 | 1 | 259 | 1 | 257 | 9,00E-142 | 431 | 100 | BAC0469\|zupT/ygiE\|sp\|P0A8H3\|ZUPT_ECOL |
| 19131_chromosome | zur/yjbK | *Phytobacter diazotrophicus* | Pd-PT1 | | NHPIPJ_04211 | BAC0470\|zur/yjbK\|sp\|P0AC51\|ZUR_ECOLI | 88.304 | 171 | 20 | 0 | 1 | 171 | 1 | 171 | 2.17e-114 | 317 | 100 | BAC0470\|zur/yjbK\|sp\|P0AC51\|ZUR_ECOLI |
| 192_plasmid_0 | arsA | *Phytobacter diazotrophicus* | Pd-PT3 | 2 | HJHEFA_0130 | BAC0030\|arsA\|sp\|P52145\|ARSA2_ECOLX | 99.142 | 583 | 5 | 0 | 1 | 583 | 1 | 583 | 0 | 1181 | 100 | BAC0030\|arsA\|sp\|P52145\|ARSA2_ECOLX |
| 192_plasmid_0 | arsB | *Phytobacter diazotrophicus* | Pd-PT3 | 2 | HJHEFA_0129 | BAC0576\|arsB\|sp\|P52146\|ARSB2_ECOLX | 99.534 | 429 | 2 | 0 | 1 | 429 | 1 | 429 | 0 | 822 | 100 | BAC0576\|arsB\|sp\|P52146\|ARSB2_ECOLX |
| 192_plasmid_0 | arsC | *Phytobacter diazotrophicus* | Pd-PT3 | 2 | HJHEFA_0054 | BAC0583\|arsC\|sp\|P52147\|ARSC2_ECOLX | 99.291 | 141 | 1 | 0 | 1 | 141 | 1 | 141 | 1.43e-102 | 285 | 100 | BAC0583\|arsC\|sp\|P52147\|ARSC2_ECOLX |
| 192_plasmid_0 | arsD | *Phytobacter diazotrophicus* | Pd-PT3 | 2 | HJHEFA_0131 | BAC0587\|arsD\|sp\|P52148\|ARSD2_ECOLX | 98.333 | 120 | 2 | 0 | 1 | 120 | 1 | 120 | 1,76E-71 | 245 | 100 | BAC0587\|arsD\|sp\|P52148\|ARSD2_ECOLX |
| 192_plasmid_0 | arsR | *Phytobacter diazotrophicus* | Pd-PT3 | 2 | HJHEFA_0132 | BAC0591\|arsR\|sp\|P52144\|ARSR2_ECOLX | 100 | 117 | 0 | 0 | 1 | 117 | 1 | 117 | 2.09e-84 | 237 | 100 | BAC0591\|arsR\|sp\|P52144\|ARSR2_ECOLX |
| 192_plasmid_0 | merA | *Phytobacter diazotrophicus* | Pd-PT3 | 2 | HJHEFA_0026 | sp\|Q51772\|MERA_PSEFL | 99.635 | 548 | 2 | 0 | 1 | 548 | 1 | 548 | 0 | 1105 | 100 | sp\|Q51772\|MERA_PSEFL |
| 192_plasmid_0 | merD | *Phytobacter diazotrophicus* | Pd-PT3 | 2 | HJHEFA_0027 | BAC0666\|merD\|tr\|O66018\|O66018_PSEST | 98.347 | 121 | 2 | 0 | 1 | 121 | 1 | 121 | 8.27e-83 | 233 | 100 | BAC0666\|merD\|tr\|O66018\|O66018_PSEST |
| 192_plasmid_0 | merE | *Phytobacter diazotrophicus* | Pd-PT3 | 2 | HJHEFA_0028 | BAC0672\|merE\|tr\|Q79BE4\|Q79BE4_PSEST | 100 | 78 | 0 | 0 | 1 | 78 | 1 | 78 | 3,10E-38 | 157 | 100 | BAC0672\|merE\|tr\|Q79BE4\|Q79BE4_PSEST |
| 192_plasmid_0 | merF | *Phytobacter diazotrophicus* | Pd-PT3 | 2 | HJHEFA_0025 | BAC0228\|merF\|tr\|Q2QCN0\|Q2QCN0_9PSED | 100 | 81 | 0 | 0 | 1 | 81 | 1 | 81 | 8,24E-40 | 159 | 100 | BAC0228\|merF\|tr\|Q2QCN0\|Q2QCN0_9PSED |
| 192_plasmid_0 | merP | *Phytobacter diazotrophicus* | Pd-PT3 | 2 | HJHEFA_0024 | sp\|Q51770\|MERP_PSEFL | 100 | 91 | 0 | 0 | 1 | 91 | 1 | 91 | 4.01e-62 | 179 | 100 | sp\|Q51770\|MERP_PSEFL |
| 192_plasmid_0 | merR2 | *Phytobacter diazotrophicus* | Pd-PT3 | 2 | HJHEFA_0022 | BAC0688\|merR2\|tr\|Q79B70\|Q79B70_PSEST | 94.444 | 144 | 8 | 0 | 1 | 144 | 1 | 144 | 1,18E-85 | 283 | 100 | BAC0688\|merR2\|tr\|Q79B70\|Q79B70_PSEST |
| 192_plasmid_0 | merT | *Phytobacter diazotrophicus* | Pd-PT3 | 2 | HJHEFA_0023 | sp\|Q51769\|MERT_PSEFL | 99.138 | 116 | 1 | 0 | 1 | 116 | 1 | 116 | 4,95E-63 | 223 | 100 | sp\|Q51769\|MERT_PSEFL |
| 192_plasmid_0 | pcoA | *Phytobacter diazotrophicus* | Pd-PT3 | 2 | HJHEFA_0174 | BAC0303\|pcoA\|sp\|Q47452\|PCOA_ECOLX | 100 | 605 | 0 | 0 | 1 | 605 | 1 | 605 | 0 | 1255 | 100 | BAC0303\|pcoA\|sp\|Q47452\|PCOA_ECOLX |
| 192_plasmid_0 | pcoB | *Phytobacter diazotrophicus* | Pd-PT3 | 2 | HJHEFA_0175 | BAC0304\|pcoB\|sp\|Q47453\|PCOB_ECOLX | 100 | 296 | 0 | 0 | 3 | 298 | 1 | 296 | 0 | 609 | 99 | BAC0304\|pcoB\|sp\|Q47453\|PCOB_ECOLX |
| 192_plasmid_0 | pcoC | *Phytobacter diazotrophicus* | Pd-PT3 | 2 | HJHEFA_0176 | BAC0305\|pcoC\|sp\|Q47454\|PCOC_ECOLX | 100 | 126 | 0 | 0 | 1 | 126 | 1 | 126 | 1,04E-75 | 256 | 100 | BAC0305\|pcoC\|sp\|Q47454\|PCOC_ECOLX |
| 192_plasmid_0 | pcoD | *Phytobacter diazotrophicus* | Pd-PT3 | 2 | HJHEFA_0177 | BAC0306\|pcoD\|sp\|Q47455\|PCOD_ECOLX | 99.676 | 309 | 1 | 0 | 1 | 309 | 1 | 309 | 0 | 611 | 100 | BAC0306\|pcoD\|sp\|Q47455\|PCOD_ECOLX |
| 192_plasmid_0 | pcoE | *Phytobacter diazotrophicus* | Pd-PT3 | 2 | HJHEFA_0180 | BAC0307\|pcoE\|sp\|Q47459\|PCOE_ECOLX | 90.972 | 144 | 13 | 0 | 1 | 144 | 1 | 144 | 1.94e-83 | 237 | 100 | BAC0307\|pcoE\|sp\|Q47459\|PCOE_ECOLX |
| 192_plasmid_0 | pcoR | *Phytobacter diazotrophicus* | Pd-PT3 | 2 | HJHEFA_0178 | BAC0308\|pcoR\|sp\|Q47456\|PCOR_ECOLX | 99.558 | 226 | 1 | 0 | 1 | 226 | 1 | 226 | 4.31e-167 | 455 | 100 | BAC0308\|pcoR\|sp\|Q47456\|PCOR_ECOLX |
| 192_plasmid_0 | pcoS | *Phytobacter diazotrophicus* | Pd-PT3 | 2 | HJHEFA_0179 | BAC0309\|pcoS\|sp\|Q47457\|PCOS_ECOLX | 98.712 | 466 | 6 | 0 | 1 | 466 | 1 | 466 | 0 | 945 | 100 | BAC0309\|pcoS\|sp\|Q47457\|PCOS_ECOLX |
| 192_plasmid_0 | silA | *Phytobacter diazotrophicus* | Pd-PT3 | 2 | HJHEFA_0167 | BAC0341\|silA\|sp\|Q9ZHC9\|SILA_SALTM | 99.141 | 1048 | 9 | 0 | 1 | 1048 | 1 | 1048 | 0 | 2103 | 100 | BAC0341\|silA\|sp\|Q9ZHC9\|SILA_SALTM |
| 192_plasmid_0 | silB | *Phytobacter diazotrophicus* | Pd-PT3 | 2 | HJHEFA_0166 | BAC0342\|silB\|sp\|Q9ZHD0\|SILB_SALTM | 96.047 | 430 | 17 | 0 | 1 | 430 | 1 | 430 | 0 | 857 | 100 | BAC0342\|silB\|sp\|Q9ZHD0\|SILB_SALTM |
| 192_plasmid_0 | silC | *Phytobacter diazotrophicus* | Pd-PT3 | 2 | HJHEFA_0164 | BAC0343\|silC\|sp\|Q9ZHD2\|SILC_SALTM | 96.746 | 461 | 15 | 0 | 1 | 461 | 1 | 461 | 0 | 908 | 100 | BAC0343\|silC\|sp\|Q9ZHD2\|SILC_SALTM |
| 192_plasmid_0 | silE | *Phytobacter diazotrophicus* | Pd-PT3 | 2 | HJHEFA_0161 | BAC0344\|silE\|sp\|Q9Z4N3\|SILE_SALTM | 81.119 | 143 | 27 | 0 | 1 | 143 | 1 | 143 | 3.52e-85 | 241 | 100 | BAC0344\|silE\|sp\|Q9Z4N3\|SILE_SALTM |
| 192_plasmid_0 | silF | *Phytobacter diazotrophicus* | Pd-PT3 | 2 | HJHEFA_0165 | tr\|R4WBT7\|R4WBT7_KLEPN | 97.436 | 117 | 3 | 0 | 1 | 117 | 1 | 117 | 1.37e-82 | 232 | 100 | tr\|R4WBT7\|R4WBT7_KLEPN |
| 192_plasmid_0 | silP | *Phytobacter diazotrophicus* | Pd-PT3 | 2 | HJHEFA_0169 | BAC0346\|silP\|sp\|Q9ZHC7\|SILP_SALTM | 98.403 | 814 | 12 | 1 | 1 | 813 | 11 | 824 | 0 | 1629 | 100 | BAC0346\|silP\|sp\|Q9ZHC7\|SILP_SALTM |
| 192_plasmid_0 | silR | *Phytobacter diazotrophicus* | Pd-PT3 | 2 | HJHEFA_0163 | BAC0347\|silR\|sp\|Q9ZHD3\|SILR_SALTM | 92.982 | 228 | 14 | 2 | 1 | 226 | 1 | 228 | 1,07E-136 | 419 | 100 | BAC0347\|silR\|sp\|Q9ZHD3\|SILR_SALTM |
| 192_plasmid_0 | silS | *Phytobacter diazotrophicus* | Pd-PT3 | 2 | HJHEFA_0162 | BAC0348\|silS\|sp\|Q9ZHD4\|SILS_SALTM | 91.498 | 494 | 38 | 3 | 1 | 490 | 1 | 494 | 0 | 907 | 99 | BAC0348\|silS\|sp\|Q9ZHD4\|SILS_SALTM |
| 192_chromosome | acrA | *Phytobacter diazotrophicus* | Pd-PT3 | | LDOOFG_02399 | BAC0005\|acrA\|sp\|P0AE06\|ACRA_ECOLI | 84.171 | 398 | 62 | 1 | 1 | 398 | 1 | 397 | 0 | 642 | 100 | BAC0005\|acrA\|sp\|P0AE06\|ACRA_ECOLI |
| 192_chromosome | acrB | *Phytobacter diazotrophicus* | Pd-PT3 | | LDOOFG_02400 | BAC0006\|acrB\|sp\|P31224\|ACRB_ECOLI | 89.323 | 1049 | 112 | 0 | 1 | 1049 | 1 | 1049 | 0 | 1910 | 100 | BAC0006\|acrB\|sp\|P31224\|ACRB_ECOLI |
| 192_chromosome | acrD | *Phytobacter diazotrophicus* | Pd-PT3 | | LDOOFG_03283 | BAC0563\|acrD\|tr\|Q8ZN77\|Q8ZN77_SALTY | 90.821 | 1035 | 95 | 0 | 1 | 1035 | 1 | 1035 | 0 | 1949 | 99 | BAC0563\|acrD\|tr\|Q8ZN77\|Q8ZN77_SALTY |
| 192_chromosome | actP/yjcG | *Phytobacter diazotrophicus* | Pd-PT3 | | LDOOFG_03743 | BAC0564\|actP/yjcG\|sp\|P32705\|ACTP_ECOL | 90.71 | 549 | 51 | 0 | 1 | 549 | 1 | 549 | 0 | 1009 | 100 | BAC0564\|actP/yjcG\|sp\|P32705\|ACTP_ECOLI |
| 192_chromosome | arsB | *Phytobacter diazotrophicus* | Pd-PT3 | | LDOOFG_01664 | BAC0578\|arsB\|tr\|O50594\|O50594_ACIMU | 95.571 | 429 | 19 | 0 | 1 | 429 | 1 | 429 | 0 | 793 | 100 | BAC0578\|arsB\|tr\|O50594\|O50594_ACIMU |
| 192_chromosome | arsC | *Phytobacter diazotrophicus* | Pd-PT3 | | LDOOFG_05097 | BAC0584\|arsC\|sp\|O50595\|ARSC_ACIMA | 94.326 | 141 | 8 | 0 | 1 | 141 | 1 | 141 | 6,54E-83 | 275 | 100 | BAC0584\|arsC\|sp\|O50595\|ARSC_ACIMA |
| 192_chromosome | arsR | *Phytobacter diazotrophicus* | Pd-PT3 | | LDOOFG_01665 | BAC0589\|arsR\|sp\|P15905\|ARSR1_ECOLX | 88.793 | 116 | 13 | 0 | 1 | 116 | 2 | 117 | 9.42e-76 | 215 | 100 | BAC0589\|arsR\|sp\|P15905\|ARSR1_ECOLX |
| 192_chromosome | baeR | *Phytobacter diazotrophicus* | Pd-PT3 | | LDOOFG_04869 | BAC0039\|baeR\|sp\|P69228\|BAER_ECOLI | 93.75 | 240 | 15 | 0 | 1 | 240 | 1 | 240 | 6,00E-154 | 461 | 100 | BAC0039\|baeR\|sp\|P69228\|BAER_ECOLI |

| | | | | | | | | | | | | | | | | | |
|---|---|---|---|---|---|---|---|---|---|---|---|---|---|---|---|---|---|
| 192_chromosome | bcr | *Phytobacter diazotrophicus* | Pd-PT3 | LDOOFG_04957 | BAC0041\|bcr\|sp\|P28246\|BCR_ECOLI | 85.859 | 396 | 56 | 0 | 1 | 396 | 1 | 396 | 0 | 662 | 99 | BAC0041\|bcr\|sp\|P28246\|BCR_ECOLI |
| 192_chromosome | copA | *Phytobacter diazotrophicus* | Pd-PT3 | LDOOFG_02378 | BAC0725\|copA\|sp\|Q59385\|COPA_ECOLI | 85.132 | 834 | 123 | 1 | 1 | 833 | 1 | 834 | 0 | 1392 | 100 | BAC0725\|copA\|sp\|Q59385\|COPA_ECOLI |
| 192_chromosome | corA | *Phytobacter diazotrophicus* | Pd-PT3 | LDOOFG_00628 | BAC0641\|corA\|sp\|P0A2R8\|CORA_SALTY | 95.253 | 316 | 15 | 0 | 1 | 316 | 1 | 316 | 0 | 616 | 100 | BAC0641\|corA\|sp\|P0A2R8\|CORA_SALTY |
| 192_chromosome | corC | *Phytobacter diazotrophicus* | Pd-PT3 | LDOOFG_01197 | BAC0088\|corC\|sp\|P0A2L3\|CORC_SALTY | 93.836 | 292 | 17 | 1 | 1 | 291 | 1 | 292 | 0 | 529 | 100 | BAC0088\|corC\|sp\|P0A2L3\|CORC_SALTY |
| 192_chromosome | corD | *Phytobacter diazotrophicus* | Pd-PT3 | LDOOFG_04355 | BAC0644\|corD\|sp\|Q56017\|APAG_SALTY | 85.6 | 125 | 18 | 0 | 1 | 125 | 1 | 125 | 1,25E-61 | 221 | 100 | BAC0644\|corD\|sp\|Q56017\|APAG_SALTY |
| 192_chromosome | cpxA | *Phytobacter diazotrophicus* | Pd-PT3 | LDOOFG_04177 | BAC0532\|cpxA\|tr\|C4WZK5\|C4WZK5_KLEPN | 94.53 | 457 | 25 | 0 | 1 | 457 | 1 | 457 | 0 | 822 | 100 | BAC0532\|cpxA\|tr\|C4WZK5\|C4WZK5_KLEPN |
| 192_chromosome | cpxR | *Phytobacter diazotrophicus* | Pd-PT3 | LDOOFG_04176 | BAC0533\|cpxR\|tr\|C4WZK6\|C4WZK6_KLEPN | 96.121 | 232 | 9 | 0 | 1 | 232 | 1 | 232 | 4.62e-155 | 425 | 100 | BAC0533\|cpxR\|tr\|C4WZK6\|C4WZK6_KLEPN |
| 192_chromosome | cueR/ybbI | *Phytobacter diazotrophicus* | Pd-PT3 | LDOOFG_02377 | BAC0105\|cueR/ybbI\|sp\|P0A9G4\|CUER_ECO | 84.328 | 134 | 21 | 0 | 1 | 134 | 1 | 134 | 2.71e-86 | 243 | 97 | BAC0105\|cueR/ybbI\|sp\|P0A9G4\|CUER_ECOL |
| 192_chromosome | cutA | *Phytobacter diazotrophicus* | Pd-PT3 | LDOOFG_00229 | BAC0113\|cutA\|sp\|P69488\|CUTA_ECOLI | 80.392 | 102 | 20 | 0 | 6 | 107 | 11 | 112 | 8.94e-61 | 177 | 95 | BAC0113\|cutA\|sp\|P69488\|CUTA_ECOLI |
| 192_chromosome | cutE/lnt | *Phytobacter diazotrophicus* | Pd-PT3 | LDOOFG_01196 | BAC0115\|cutE/lnt\|sp\|P23930\|LNT_ECOLI | 82.812 | 512 | 88 | 0 | 1 | 512 | 1 | 512 | 0 | 878 | 100 | BAC0115\|cutE/lnt\|sp\|P23930\|LNT_ECOLI |
| 192_chromosome | dsbA | *Phytobacter diazotrophicus* | Pd-PT3 | LDOOFG_03087 | BAC0136\|dsbA\|sp\|P0AEG4\|DSBA_ECOLI | 80.769 | 208 | 39 | 1 | 1 | 207 | 1 | 208 | 3,51E-114 | 360 | 100 | BAC0136\|dsbA\|sp\|P0AEG4\|DSBA_ECOLI |
| 192_chromosome | dsbB | *Phytobacter diazotrophicus* | Pd-PT3 | LDOOFG_00749 | BAC0137\|dsbB\|sp\|P0A6M2\|DSBB_ECOLI | 82.386 | 176 | 31 | 0 | 1 | 176 | 1 | 176 | 6,46E-97 | 311 | 100 | BAC0137\|dsbB\|sp\|P0A6M2\|DSBB_ECOLI |
| 192_chromosome | dsbC | *Phytobacter diazotrophicus* | Pd-PT3 | LDOOFG_04086 | BAC0138\|dsbC\|sp\|P0AEG6\|DSBC_ECOLI | 81.435 | 237 | 43 | 1 | 1 | 237 | 1 | 236 | 3,10E-132 | 408 | 100 | BAC0138\|dsbC\|sp\|P0AEG6\|DSBC_ECOLI |
| 192_chromosome | emmdR | *Phytobacter diazotrophicus* | Pd-PT3 | LDOOFG_01952 | BAC0146\|emmdR\|tr\|D5CJ69\|D5CJ69_ENTC | 89.542 | 459 | 48 | 0 | 1 | 459 | 1 | 459 | 0 | 825 | 99 | BAC0146\|emmdR\|tr\|D5CJ69\|D5CJ69_ENTCC |
| 192_chromosome | emrA | *Phytobacter diazotrophicus* | Pd-PT3 | LDOOFG_02438 | BAC0147\|emrA\|sp\|P27303\|EMRA_ECOLI | 83.077 | 390 | 66 | 0 | 1 | 390 | 1 | 390 | 0 | 659 | 100 | BAC0147\|emrA\|sp\|P27303\|EMRA_ECOLI |
| 192_chromosome | emrB | *Phytobacter diazotrophicus* | Pd-PT3 | LDOOFG_02439 | BAC0148\|emrB\|sp\|P0AEJ0\|EMRB_ECOLI | 94.024 | 502 | 30 | 0 | 1 | 502 | 1 | 502 | 0 | 939 | 98 | BAC0148\|emrB\|sp\|P0AEJ0\|EMRB_ECOLI |
| 192_chromosome | emrD | *Phytobacter diazotrophicus* | Pd-PT3 | LDOOFG_02969 | BAC0149\|emrD\|sp\|P31442\|EMRD_ECOLI | 82.188 | 393 | 69 | 1 | 1 | 393 | 1 | 392 | 0 | 567 | 95 | BAC0149\|emrD\|sp\|P31442\|EMRD_ECOLI |
| 192_chromosome | emrR | *Phytobacter diazotrophicus* | Pd-PT3 | LDOOFG_02437 | BAC0559\|emrR\|sp\|P0ACR9\|MPRA_ECOLI | 90.857 | 175 | 16 | 0 | 1 | 175 | 1 | 175 | 4.55e-121 | 334 | 99 | BAC0559\|emrR\|sp\|P0ACR9\|MPRA_ECOLI |
| 192_chromosome | fabI | *Phytobacter diazotrophicus* | Pd-PT3 | LDOOFG_00964 | BAC0156\|fabI\|sp\|P0AEK4\|FABI_ECOLI | 93.893 | 262 | 16 | 0 | 1 | 262 | 1 | 262 | 0 | 510 | 100 | BAC0156\|fabI\|sp\|P0AEK4\|FABI_ECOLI |
| 192_chromosome | fieF/yiip | *Phytobacter diazotrophicus* | Pd-PT3 | LDOOFG_04174 | BAC0167\|fieF/yiip\|sp\|P69380\|FIEF_ECOLI | 88.014 | 292 | 35 | 0 | 1 | 292 | 1 | 292 | 0 | 516 | 99 | BAC0167\|fieF/yiip\|sp\|P69380\|FIEF_ECOLI |
| 192_chromosome | glpF | *Phytobacter diazotrophicus* | Pd-PT3 | LDOOFG_04161 | BAC0181\|glpF\|sp\|P0AER0\|GLPF_ECOLI | 89.362 | 282 | 29 | 1 | 1 | 282 | 1 | 281 | 0 | 515 | 100 | BAC0181\|glpF\|sp\|P0AER0\|GLPF_ECOLI |
| 192_chromosome | ibpA | *Phytobacter diazotrophicus* | Pd-PT3 | LDOOFG_02979 | BAC0194\|ibpA\|sp\|P0C054\|IBPA_ECOLI | 94.161 | 137 | 8 | 0 | 1 | 137 | 1 | 137 | 9,34E-80 | 265 | 100 | BAC0194\|ibpA\|sp\|P0C054\|IBPA_ECOLI |
| 192_chromosome | ibpB | *Phytobacter diazotrophicus* | Pd-PT3 | LDOOFG_02978 | BAC0195\|ibpB\|sp\|P0C058\|IBPB_ECOLI | 80.282 | 142 | 28 | 0 | 1 | 142 | 1 | 142 | 1.6e-85 | 242 | 100 | BAC0195\|ibpB\|sp\|P0C058\|IBPB_ECOLI |
| 192_chromosome | iclR | *Phytobacter diazotrophicus* | Pd-PT3 | LDOOFG_03215 | BAC0196\|iclR\|sp\|P16528\|ICLR_ECOLI | 87.591 | 274 | 34 | 0 | 1 | 274 | 1 | 274 | 0 | 497 | 99 | BAC0196\|iclR\|sp\|P16528\|ICLR_ECOLI |
| 192_chromosome | kexD | *Phytobacter diazotrophicus* | Pd-PT3 | LDOOFG_00156 | BAC0492\|kexD\|tr\|A6TA71\|A6TA71_KLEP7 | 86.307 | 1037 | 142 | 0 | 1 | 1037 | 1 | 1037 | 0 | 1841 | 99 | BAC0492\|kexD\|tr\|A6TA71\|A6TA71_KLEP7 |
| 192_chromosome | kpnE | *Phytobacter diazotrophicus* | Pd-PT3 | LDOOFG_00548 | BAC0476\|kpnE\|tr\|C4X7Z3\|C4X7Z3_KLEPN | 81.667 | 120 | 22 | 0 | 1 | 120 | 1 | 120 | 1.69e-65 | 189 | 100 | BAC0476\|kpnE\|tr\|C4X7Z3\|C4X7Z3_KLEPN |
| 192_chromosome | kpnF | *Phytobacter diazotrophicus* | Pd-PT3 | LDOOFG_00549 | BAC0477\|kpnF\|tr\|C4X7Z4\|C4X7Z4_KLEPN | 82.569 | 109 | 19 | 0 | 1 | 109 | 1 | 109 | 3.51e-62 | 180 | 100 | BAC0477\|kpnF\|tr\|C4X7Z4\|C4X7Z4_KLEPN |
| 192_chromosome | kpnO | *Phytobacter diazotrophicus* | Pd-PT3 | LDOOFG_04979 | BAC0529\|kpnO\|tr\|C4XBC3\|C4XBC3_KLEPN | 82.4 | 375 | 54 | 3 | 1 | 373 | 1 | 365 | 0 | 609 | 100 | BAC0529\|kpnO\|tr\|C4XBC3\|C4XBC3_KLEPN |
| 192_chromosome | marA | *Phytobacter diazotrophicus* | Pd-PT3 | LDOOFG_02588 | BAC0560\|marA\|sp\|P0ACH5\|MARA_ECOLI | 92.126 | 127 | 10 | 0 | 1 | 127 | 1 | 127 | 2,63E-71 | 245 | 100 | BAC0560\|marA\|sp\|P0ACH5\|MARA_ECOLI |
| 192_chromosome | marR | *Phytobacter diazotrophicus* | Pd-PT3 | LDOOFG_02587 | BAC0561\|marR\|sp\|P27245\|MARR_ECOLI | 87.5 | 144 | 18 | 0 | 11 | 154 | 1 | 144 | 5,68E-79 | 266 | 94 | BAC0561\|marR\|sp\|P27245\|MARR_ECOLI |
| 192_chromosome | mdfA/cmr | *Phytobacter diazotrophicus* | Pd-PT3 | LDOOFG_00472 | BAC0208\|mdfA/cmr\|sp\|P0AEY8\|MDFA_ECO | 86.797 | 409 | 54 | 0 | 1 | 409 | 1 | 409 | 0 | 712 | 99 | BAC0208\|mdfA/cmr\|sp\|P0AEY8\|MDFA_ECOL |
| 192_chromosome | mdtB/yegN | *Phytobacter diazotrophicus* | Pd-PT3 | LDOOFG_04865 | BAC0211\|mdtB/yegN\|sp\|P76398\|MDTB_ECO | 90.288 | 1040 | 101 | 0 | 1 | 1040 | 1 | 1040 | 0 | 1839 | 100 | BAC0211\|mdtB/yegN\|sp\|P76398\|MDTB_ECOL |
| 192_chromosome | mdtC/yegO | *Phytobacter diazotrophicus* | Pd-PT3 | LDOOFG_04866 | BAC0212\|mdtC/yegO\|sp\|P76399\|MDTC_ECO | 89.659 | 1025 | 106 | 0 | 1 | 1025 | 1 | 1025 | 0 | 1822 | 100 | BAC0212\|mdtC/yegO\|sp\|P76399\|MDTC_ECO |
| 192_chromosome | mdtG/yceE | *Phytobacter diazotrophicus* | Pd-PT3 | LDOOFG_01507 | BAC0215\|mdtG/yceE\|sp\|P25744\|MDTG_ECO | 83.168 | 404 | 68 | 0 | 2 | 405 | 5 | 408 | 0 | 660 | 99 | BAC0215\|mdtG/yceE\|sp\|P25744\|MDTG_ECO |
| 192_chromosome | mdtK/ydhE | *Phytobacter diazotrophicus* | Pd-PT3 | LDOOFG_01276 | BAC0218\|mdtK/ydhE\|sp\|P37340\|MDTK_ECO | 89.497 | 457 | 48 | 0 | 1 | 457 | 1 | 457 | 0 | 815 | 100 | BAC0218\|mdtK/ydhE\|sp\|P37340\|MDTK_ECOL |
| 192_chromosome | mgtA | *Phytobacter diazotrophicus* | Pd-PT3 | LDOOFG_03598 | BAC0087\|mgtA\|sp\|P0ABB8\|ATMA_ECOLI | 85.017 | 901 | 132 | 1 | 1 | 901 | 1 | 898 | 0 | 1599 | 100 | BAC0087\|mgtA\|sp\|P0ABB8\|ATMA_ECOLI |
| 192_chromosome | mntH/yfeP | *Phytobacter diazotrophicus* | Pd-PT3 | LDOOFG_01929 | BAC0251\|mntH/yfeP\|sp\|P0A769\|MNTH_ECO | 90.049 | 412 | 41 | 0 | 1 | 412 | 1 | 412 | 0 | 730 | 100 | BAC0251\|mntH/yfeP\|sp\|P0A769\|MNTH_ECOL |
| 192_chromosome | mntP/yebN | *Phytobacter diazotrophicus* | Pd-PT3 | LDOOFG_00775 | BAC0252\|mntP/yebN\|sp\|P76264\|MNTP_ECO | 82.258 | 186 | 33 | 0 | 1 | 186 | 1 | 186 | 3.58e-113 | 315 | 99 | BAC0252\|mntP/yebN\|sp\|P76264\|MNTP_ECO |
| 192_chromosome | mntR | *Phytobacter diazotrophicus* | Pd-PT3 | LDOOFG_04750 | BAC0253\|mntR\|sp\|P0A9F1\|MNTR_ECOLI | 89.542 | 153 | 15 | 1 | 1 | 152 | 1 | 153 | 6,73E-81 | 269 | 97 | BAC0253\|mntR\|sp\|P0A9F1\|MNTR_ECOLI |
| 192_chromosome | modA | *Phytobacter diazotrophicus* | Pd-PT3 | LDOOFG_01116 | BAC0609\|modA\|sp\|P37329\|MODA_ECOLI | 84.314 | 255 | 40 | 0 | 1 | 255 | 1 | 255 | 1,48E-145 | 444 | 99 | BAC0609\|modA\|sp\|P37329\|MODA_ECOLI |
| 192_chromosome | modB | *Phytobacter diazotrophicus* | Pd-PT3 | LDOOFG_01115 | BAC0610\|modB\|sp\|P0AF01\|MODB_ECOLI | 91.703 | 229 | 19 | 0 | 1 | 229 | 1 | 229 | 1.23e-140 | 388 | 100 | BAC0610\|modB\|sp\|P0AF01\|MODB_ECOLI |
| 192_chromosome | modC | *Phytobacter diazotrophicus* | Pd-PT3 | LDOOFG_01114 | BAC0611\|modC\|sp\|P09833\|MODC_ECOLI | 85.795 | 352 | 50 | 0 | 1 | 352 | 1 | 352 | 0 | 582 | 100 | BAC0611\|modC\|sp\|P09833\|MODC_ECOLI |
| 192_chromosome | modE | *Phytobacter diazotrophicus* | Pd-PT3 | LDOOFG_01119 | BAC0608\|modE\|sp\|P0A9G8\|MODE_ECOLI | 81.679 | 262 | 48 | 0 | 1 | 262 | 1 | 262 | 1.03e-141 | 394 | 100 | BAC0608\|modE\|sp\|P0A9G8\|MODE_ECOLI |
| 192_chromosome | nfsA | *Phytobacter diazotrophicus* | Pd-PT3 | LDOOFG_00488 | BAC0540\|nfsA\|sp\|P17117\|NFSA_ECOLI | 82.083 | 240 | 43 | 0 | 1 | 240 | 1 | 240 | 1,13E-128 | 399 | 100 | BAC0540\|nfsA\|sp\|P17117\|NFSA_ECOLI |
| 192_chromosome | nikA | *Phytobacter diazotrophicus* | Pd-PT3 | LDOOFG_02237 | BAC0270\|nikA\|sp\|P33590\|NIKA_ECOLI | 81.071 | 523 | 99 | 0 | 1 | 523 | 2 | 524 | 0 | 901 | 100 | BAC0270\|nikA\|sp\|P33590\|NIKA_ECOLI |
| 192_chromosome | nikB | *Phytobacter diazotrophicus* | Pd-PT3 | LDOOFG_02236 | BAC0271\|nikB\|sp\|P33591\|NIKB_ECOLI | 83.758 | 314 | 51 | 0 | 1 | 314 | 1 | 314 | 0 | 545 | 100 | BAC0271\|nikB\|sp\|P33591\|NIKB_ECOLI |
| 192_chromosome | nikC | *Phytobacter diazotrophicus* | Pd-PT3 | LDOOFG_02235 | BAC0272\|nikC\|sp\|P0AFA9\|NIKC_ECOLI | 84.477 | 277 | 43 | 0 | 1 | 277 | 1 | 277 | 5.59e-163 | 449 | 100 | BAC0272\|nikC\|sp\|P0AFA9\|NIKC_ECOLI |
| 192_chromosome | nikR | *Phytobacter diazotrophicus* | Pd-PT3 | LDOOFG_02232 | BAC0275\|nikR\|sp\|P0A6Z6\|NIKR_ECOLI | 82.576 | 132 | 23 | 0 | 1 | 132 | 1 | 132 | 2,03E-52 | 199 | 89 | BAC0275\|nikR\|sp\|P0A6Z6\|NIKR_ECOLI |
| 192_chromosome | oqxA | *Phytobacter diazotrophicus* | Pd-PT3 | LDOOFG_02076 | BAC0294\|oqxA\|tr\|Q69HW3\|Q69HW3_ECOL | 90.537 | 391 | 37 | 0 | 1 | 391 | 1 | 391 | 0 | 682 | 100 | BAC0294\|oqxA\|tr\|Q69HW3\|Q69HW3_ECOLX |
| 192_chromosome | oqxB | *Phytobacter diazotrophicus* | Pd-PT3 | LDOOFG_02075 | BAC0295\|oqxB\|tr\|Q69HW2\|Q69HW2_ECOL | 96.952 | 1050 | 32 | 0 | 1 | 1050 | 1 | 1050 | 0 | 2056 | 100 | BAC0295\|oqxB\|tr\|Q69HW2\|Q69HW2_ECOLX |
| 192_chromosome | ostA/lptD | *Phytobacter diazotrophicus* | Pd-PT3 | LDOOFG_04351 | BAC0296\|ostA/lptD\|sp\|P31554\|LPTD_ECOLI | 80.838 | 788 | 144 | 3 | 9 | 793 | 1 | 784 | 0 | 1347 | 99 | BAC0296\|ostA/lptD\|sp\|P31554\|LPTD_ECOLI |
| 192_chromosome | oxyRkp | *Phytobacter diazotrophicus* | Pd-PT3 | LDOOFG_04125 | BAC0536\|oxyRkp\|tr\|C4WZN6\|C4WZN6_KLE | 97.705 | 305 | 7 | 0 | 1 | 305 | 1 | 305 | 0 | 611 | 100 | BAC0536\|oxyRkp\|tr\|C4WZN6\|C4WZN6_KLEP |
| 192_chromosome | phoB | *Phytobacter diazotrophicus* | Pd-PT3 | LDOOFG_01429 | BAC0530\|phoB\|tr\|C4X6T6\|C4X6T6_KLEPN | 90.991 | 222 | 20 | 0 | 1 | 222 | 15 | 236 | 3,26E-136 | 417 | 99 | BAC0530\|phoB\|tr\|C4X6T6\|C4X6T6_KLEPN |
| 192_chromosome | phoR | *Phytobacter diazotrophicus* | Pd-PT3 | LDOOFG_01430 | BAC0531\|phoR\|tr\|C4X6T5\|C4X6T5_KLEPN | 81.12 | 482 | 90 | 1 | 1 | 481 | 1 | 482 | 0 | 828 | 99 | BAC0531\|phoR\|tr\|C4X6T5\|C4X6T5_KLEPN |
| 192_chromosome | pitA | *Phytobacter diazotrophicus* | Pd-PT3 | LDOOFG_02673 | BAC0312\|pitA\|sp\|P0AFJ7\|PITA_ECOLI | 86.172 | 499 | 68 | 1 | 1 | 498 | 1 | 499 | 0 | 848 | 100 | BAC0312\|pitA\|sp\|P0AFJ7\|PITA_ECOLI |
| 192_chromosome | pstA | *Phytobacter diazotrophicus* | Pd-PT3 | LDOOFG_03009 | BAC0315\|pstA\|sp\|P07654\|PSTA_ECOLI | 91.525 | 295 | 25 | 0 | 1 | 295 | 1 | 295 | 0 | 544 | 100 | BAC0315\|pstA\|sp\|P07654\|PSTA_ECOLI |
| 192_chromosome | pstB | *Phytobacter diazotrophicus* | Pd-PT3 | LDOOFG_03008 | BAC0316\|pstB\|sp\|P0AAH0\|PSTB_ECOLI | 97.276 | 257 | 7 | 0 | 1 | 257 | 1 | 257 | 0 | 526 | 100 | BAC0316\|pstB\|sp\|P0AAH0\|PSTB_ECOLI |
| 192_chromosome | pstC | *Phytobacter diazotrophicus* | Pd-PT3 | LDOOFG_03010 | BAC0317\|pstC\|sp\|P0AGH8\|PSTC_ECOLI | 94.671 | 319 | 17 | 0 | 1 | 319 | 1 | 319 | 0 | 592 | 100 | BAC0317\|pstC\|sp\|P0AGH8\|PSTC_ECOLI |
| 192_chromosome | pstS | *Phytobacter diazotrophicus* | Pd-PT3 | LDOOFG_03011 | BAC0318\|pstS\|sp\|P0AG82\|PSTS_ECOLI | 87.572 | 346 | 43 | 0 | 1 | 346 | 1 | 346 | 0 | 601 | 100 | BAC0318\|pstS\|sp\|P0AG82\|PSTS_ECOLI |
| 192_chromosome | rcnR/yohL | *Phytobacter diazotrophicus* | Pd-PT3 | LDOOFG_03365 | BAC0332\|rcnR/yohL\|sp\|P64530\|RCNR_ECO | 87.778 | 90 | 11 | 0 | 1 | 90 | 1 | 90 | 2,23E-39 | 161 | 100 | BAC0332\|rcnR/yohL\|sp\|P64530\|RCNR_ECOL |
| 192_chromosome | robA | *Phytobacter diazotrophicus* | Pd-PT3 | LDOOFG_03467 | BAC0334\|robA\|sp\|P0ACI0\|ROB_ECOLI | 82.007 | 289 | 52 | 0 | 1 | 289 | 1 | 289 | 0 | 498 | 100 | BAC0334\|robA\|sp\|P0ACI0\|ROB_ECOLI |
| 192_chromosome | rpoS | *Phytobacter diazotrophicus* | Pd-PT3 | LDOOFG_02709 | BAC0335\|rpoS\|sp\|P35540\|RPOS_SHIFL | 98.788 | 330 | 4 | 0 | 1 | 330 | 1 | 330 | 0 | 652 | 100 | BAC0335\|rpoS\|sp\|P35540\|RPOS_SHIFL |
| 192_chromosome | smdA | *Phytobacter diazotrophicus* | Pd-PT3 | LDOOFG_01040 | BAC0353\|smdA\|tr\|A7VN01\|A7VN01_SERMA | 81.261 | 587 | 110 | 0 | 1 | 587 | 1 | 587 | 0 | 953 | 100 | BAC0353\|smdA\|tr\|A7VN01\|A7VN01_SERMA |
| 192_chromosome | sodA | *Phytobacter diazotrophicus* | Pd-PT3 | LDOOFG_04181 | BAC0368\|sodA\|sp\|P00448\|SODM_ECOLI | 96.117 | 206 | 8 | 0 | 1 | 206 | 1 | 206 | 1,37E-135 | 414 | 100 | BAC0368\|sodA\|sp\|P00448\|SODM_ECOLI |
| 192_chromosome | sodB | *Phytobacter diazotrophicus* | Pd-PT3 | LDOOFG_01266 | BAC0707\|sodB\|sp\|P0AGD3\|SODF_ECOLI | 90.155 | 193 | 19 | 0 | 1 | 193 | 1 | 193 | 7,15E-118 | 365 | 100 | BAC0707\|sodB\|sp\|P0AGD3\|SODF_ECOLI |
| 192_chromosome | soxR | *Phytobacter diazotrophicus* | Pd-PT3 | LDOOFG_03753 | BAC0370\|soxR\|sp\|P0ACS2\|SOXR_ECOLI | 89.474 | 152 | 16 | 0 | 1 | 152 | 1 | 152 | 3,31E-85 | 282 | 100 | BAC0370\|soxR\|sp\|P0ACS2\|SOXR_ECOLI |
| 192_chromosome | soxS | *Phytobacter diazotrophicus* | Pd-PT3 | LDOOFG_03754 | BAC0371\|soxS\|sp\|P0A9E2\|SOXS_ECOLI | 90.476 | 105 | 10 | 0 | 1 | 105 | 1 | 105 | 3.8e-69 | 197 | 98 | BAC0371\|soxS\|sp\|P0A9E2\|SOXS_ECOLI |
| 192_chromosome | sugE | *Phytobacter diazotrophicus* | Pd-PT3 | LDOOFG_00213 | BAC0378\|sugE\|sp\|P69937\|SUGE_ECOLI | 87.5 | 104 | 13 | 0 | 1 | 104 | 1 | 104 | 3.75e-59 | 172 | 99 | BAC0378\|sugE\|sp\|P69937\|SUGE_ECOLI |
| 192_chromosome | tolC | *Phytobacter diazotrophicus* | Pd-PT3 | LDOOFG_04689 | BAC0393\|tolC\|sp\|P02930\|TOLC_ECOLI | 86.27 | 488 | 55 | 3 | 1 | 480 | 1 | 484 | 0 | 825 | 99 | BAC0393\|tolC\|sp\|P02930\|TOLC_ECOLI |
| 192_chromosome | ychH | *Phytobacter diazotrophicus* | Pd-PT3 | LDOOFG_00075 | BAC0434\|ychH\|sp\|P0AB49\|YCHH_ECOLI | 84.783 | 92 | 13 | 1 | 1 | 91 | 1 | 92 | 1,77E-29 | 137 | 100 | BAC0434\|ychH\|sp\|P0AB49\|YCHH_ECOLI |
| 192_chromosome | yieF | *Phytobacter diazotrophicus* | Pd-PT3 | LDOOFG_03001 | BAC0541\|yieF\|sp\|P0AGE6\|YIEF_ECOLI | 86.096 | 187 | 26 | 0 | 1 | 187 | 1 | 187 | 1,01E-105 | 337 | 99 | BAC0541\|yieF\|sp\|P0AGE6\|YIEF_ECOLI |
| 192_chromosome | zntR/yhdM | *Phytobacter diazotrophicus* | Pd-PT3 | LDOOFG_02291 | BAC0462\|zntR/yhdM\|sp\|P0ACS5\|ZNTR_ECO | 87.591 | 137 | 17 | 0 | 1 | 137 | 1 | 137 | 2.39e-90 | 254 | 99 | BAC0462\|zntR/yhdM\|sp\|P0ACS5\|ZNTR_ECO |
| 192_chromosome | znuB/yebI | *Phytobacter diazotrophicus* | Pd-PT3 | LDOOFG_03045 | BAC0464\|znuB/yebI\|sp\|P39832\|ZNUB_ECOL | 93.487 | 261 | 17 | 0 | 1 | 261 | 1 | 261 | 2,13E-159 | 479 | 100 | BAC0464\|znuB/yebI\|sp\|P39832\|ZNUB_ECOL |
| 192_chromosome | znuC/yebM | *Phytobacter diazotrophicus* | Pd-PT3 | LDOOFG_03046 | BAC0465\|znuC/yebM\|sp\|P0A9X1\|ZNUC_EC | 88.4 | 250 | 29 | 0 | 1 | 250 | 1 | 250 | 5,21E-150 | 452 | 99 | BAC0465\|znuC/yebM\|sp\|P0A9X1\|ZNUC_ECO |
| 192_chromosome | zraR/hydH | *Phytobacter diazotrophicus* | Pd-PT3 | LDOOFG_00782 | BAC0467\|zraR/hydH\|sp\|P14375\|ZRAR_ECO | 83.521 | 443 | 71 | 1 | 1 | 443 | 1 | 441 | 0 | 746 | 100 | BAC0467\|zraR/hydH\|sp\|P14375\|ZRAR_ECOL |
| 192_chromosome | zupT/ygiE | *Phytobacter diazotrophicus* | Pd-PT3 | LDOOFG_04685 | BAC0469\|zupT/ygiE\|sp\|P0A8H3\|ZUPT_ECO | 88.803 | 259 | 27 | 1 | 1 | 259 | 1 | 257 | 9,00E-142 | 431 | 100 | BAC0469\|zupT/ygiE\|sp\|P0A8H3\|ZUPT_ECOL |
| 192_chromosome | zur/yjbK | *Phytobacter diazotrophicus* | Pd-PT3 | LDOOFG_01890 | BAC0470\|zur/yjbK\|sp\|P0AC51\|ZUR_ECOLI | 88.304 | 171 | 20 | 0 | 1 | 171 | 1 | 171 | 1.9e-114 | 317 | 100 | BAC0470\|zur/yjbK\|sp\|P0AC51\|ZUR_ECOLI |
| 19278_chromome | acrA | *Phytobacter ursingii* | Pu-PT4a | CDFFOJ_04870 | BAC0005\|acrA\|sp\|P0AE06\|ACRA_ECOLI | 84.962 | 399 | 58 | 1 | 1 | 399 | 1 | 397 | 0 | 650 | 100 | BAC0005\|acrA\|sp\|P0AE06\|ACRA_ECOLI |
| 19278_chromome | acrB | *Phytobacter ursingii* | Pu-PT4a | CDFFOJ_04869 | BAC0006\|acrB\|sp\|P31224\|ACRB_ECOLI | 89.418 | 1049 | 111 | 0 | 1 | 1049 | 1 | 1049 | 0 | 1913 | 100 | BAC0006\|acrB\|sp\|P31224\|ACRB_ECOLI |
| 19278_chromome | acrD | *Phytobacter ursingii* | Pu-PT4a | CDFFOJ_01817 | BAC0563\|acrD\|tr\|Q8ZN77\|Q8ZN77_SALTY | 90.531 | 1035 | 98 | 0 | 1 | 1035 | 1 | 1035 | 0 | 1940 | 99 | BAC0563\|acrD\|tr\|Q8ZN77\|Q8ZN77_SALTY |
| 19278_chromome | actP/yjcG | *Phytobacter ursingii* | Pu-PT4a | CDFFOJ_05463 | BAC0564\|actP/yjcG\|sp\|P32705\|ACTP_ECOL | 91.075 | 549 | 49 | 0 | 1 | 549 | 1 | 549 | 0 | 1011 | 100 | BAC0564\|actP/yjcG\|sp\|P32705\|ACTP_ECOLI |
| 19278_chromome | arsA | *Phytobacter ursingii* | Pu-PT4a | CDFFOJ_03104 | BAC0030\|arsA\|sp\|P52145\|ARSA2_ECOLX | 99.142 | 583 | 5 | 0 | 1 | 583 | 1 | 583 | 0 | 1181 | 100 | BAC0030\|arsA\|sp\|P52145\|ARSA2_ECOLX |
| 19278_chromome | arsA | *Phytobacter ursingii* | Pu-PT4a | CDFFOJ_03469 | BAC0030\|arsA\|sp\|P52145\|ARSA2_ECOLX | 99.142 | 583 | 5 | 0 | 1 | 583 | 1 | 583 | 0 | 1181 | 100 | BAC0030\|arsA\|sp\|P52145\|ARSA2_ECOLX |
| 19278_chromome | arsB | *Phytobacter ursingii* | Pu-PT4a | CDFFOJ_03105 | BAC0576\|arsB\|sp\|P52146\|ARSB2_ECOLX | 99.534 | 429 | 2 | 0 | 1 | 429 | 1 | 429 | 0 | 822 | 100 | BAC0576\|arsB\|sp\|P52146\|ARSB2_ECOLX |
| 19278_chromome | arsB | *Phytobacter ursingii* | Pu-PT4a | CDFFOJ_03468 | BAC0576\|arsB\|sp\|P52146\|ARSB2_ECOLX | 99.534 | 429 | 2 | 0 | 1 | 429 | 1 | 429 | 0 | 822 | 100 | BAC0576\|arsB\|sp\|P52146\|ARSB2_ECOLX |
| 19278_chromome | arsC | *Phytobacter ursingii* | Pu-PT4a | CDFFOJ_03106 | BAC0583\|arsC\|sp\|P52147\|ARSC2_ECOLX | 99.291 | 141 | 1 | 0 | 1 | 141 | 1 | 141 | 1.43e-102 | 285 | 100 | BAC0583\|arsC\|sp\|P52147\|ARSC2_ECOLX |
| 19278_chromome | arsC | *Phytobacter ursingii* | Pu-PT4a | CDFFOJ_03467 | BAC0583\|arsC\|sp\|P52147\|ARSC2_ECOLX | 99.291 | 141 | 1 | 0 | 1 | 141 | 1 | 141 | 1.43e-102 | 285 | 100 | BAC0583\|arsC\|sp\|P52147\|ARSC2_ECOLX |
| 19278_chromome | arsD | *Phytobacter ursingii* | Pu-PT4a | CDFFOJ_03103 | BAC0587\|arsD\|sp\|P52148\|ARSD2_ECOLX | 98.333 | 120 | 2 | 0 | 1 | 120 | 1 | 120 | 1,76E-71 | 245 | 100 | BAC0587\|arsD\|sp\|P52148\|ARSD2_ECOLX |
| 19278_chromome | arsD | *Phytobacter ursingii* | Pu-PT4a | CDFFOJ_03470 | BAC0587\|arsD\|sp\|P52148\|ARSD2_ECOLX | 98.333 | 120 | 2 | 0 | 1 | 120 | 1 | 120 | 1,76E-71 | 245 | 100 | BAC0587\|arsD\|sp\|P52148\|ARSD2_ECOLX |
| 19278_chromome | arsR | *Phytobacter ursingii* | Pu-PT4a | CDFFOJ_03102 | BAC0591\|arsR\|sp\|P52144\|ARSR2_ECOLX | 100 | 117 | 0 | 0 | 1 | 117 | 1 | 117 | 2.09e-84 | 237 | 100 | BAC0591\|arsR\|sp\|P52144\|ARSR2_ECOLX |
| 19278_chromome | arsR | *Phytobacter ursingii* | Pu-PT4a | CDFFOJ_03471 | BAC0591\|arsR\|sp\|P52144\|ARSR2_ECOLX | 100 | 117 | 0 | 0 | 1 | 117 | 1 | 117 | 2.09e-84 | 237 | 100 | BAC0591\|arsR\|sp\|P52144\|ARSR2_ECOLX |

| | | | | | | | | | | | | | | | | | | |
|---|---|---|---|---|---|---|---|---|---|---|---|---|---|---|---|---|---|---|
| 19278_chromome | baeR | *Phytobacter ursingii* | Pu-PT4a | | CDFFOJ_02116 | BAC0039\|baeR\|sp\|P69228\|BAER_ECOLI | 93.333 | 240 | 16 | 0 | 1 | 240 | 1 | 240 | 1,82E-151 | 457 | 100 | BAC0039\|baeR\|sp\|P69228\|BAER_ECOLI |
| 19278_chromome | bcr | *Phytobacter ursingii* | Pu-PT4a | | CDFFOJ_02026 | BAC0041\|bcr\|sp\|P28246\|BCR_ECOLI | 86.364 | 396 | 54 | 0 | 1 | 396 | 1 | 396 | 0 | 663 | 99 | BAC0041\|bcr\|sp\|P28246\|BCR_ECOLI |
| 19278_chromome | bhsA/ycfR/com | *Phytobacter ursingii* | Pu-PT4a | | CDFFOJ_02537 | BAC0049\|bhsA/ycfR/comC\|sp\|P0AB40\|BHSA | 81.176 | 85 | 16 | 0 | 1 | 85 | 1 | 85 | 8.06e-48 | 142 | 100 | BAC0049\|bhsA/ycfR/comC\|sp\|P0AB40\|BHSA_ |
| 19278_chromome | copA | *Phytobacter ursingii* | Pu-PT4a | | CDFFOJ_04892 | BAC0725\|copA\|sp\|Q59385\|COPA_ECOLI | 84.892 | 834 | 125 | 1 | 1 | 833 | 1 | 834 | 0 | 1397 | 100 | BAC0725\|copA\|sp\|Q59385\|COPA_ECOLI |
| 19278_chromome | corA | *Phytobacter ursingii* | Pu-PT4a | | CDFFOJ_00703 | BAC0641\|corA\|sp\|P0A2R8\|CORA_SALTY | 95.253 | 316 | 15 | 0 | 1 | 316 | 1 | 316 | 0 | 616 | 100 | BAC0641\|corA\|sp\|P0A2R8\|CORA_SALTY |
| 19278_chromome | corC | *Phytobacter ursingii* | Pu-PT4a | | CDFFOJ_04343 | BAC0088\|corC\|sp\|P0A2L3\|CORC_SALTY | 94.178 | 292 | 16 | 1 | 1 | 291 | 1 | 292 | 0 | 529 | 100 | BAC0088\|corC\|sp\|P0A2L3\|CORC_SALTY |
| 19278_chromome | corD | *Phytobacter ursingii* | Pu-PT4a | | CDFFOJ_05101 | BAC0644\|corD\|sp\|Q56017\|APAG_SALTY | 85.6 | 125 | 18 | 0 | 1 | 125 | 1 | 125 | 1,25E-61 | 221 | 100 | BAC0644\|corD\|sp\|Q56017\|APAG_SALTY |
| 19278_chromome | cpxA | *Phytobacter ursingii* | Pu-PT4a | | CDFFOJ_00586 | BAC0532\|cpxA\|tr\|C4WZK5\|C4WZK5_KLEPN | 94.092 | 457 | 27 | 0 | 1 | 457 | 1 | 457 | 0 | 817 | 100 | BAC0532\|cpxA\|tr\|C4WZK5\|C4WZK5_KLEPN |
| 19278_chromome | cpxR | *Phytobacter ursingii* | Pu-PT4a | | CDFFOJ_00587 | BAC0533\|cpxR\|tr\|C4WZK6\|C4WZK6_KLEPN | 96.121 | 232 | 9 | 0 | 1 | 232 | 1 | 232 | 4.62e-155 | 425 | 100 | BAC0533\|cpxR\|tr\|C4WZK6\|C4WZK6_KLEPN |
| 19278_chromome | cueR/ybbI | *Phytobacter ursingii* | Pu-PT4a | | CDFFOJ_04893 | BAC0105\|cueR/ybbI\|sp\|P0A9G4\|CUER_ECO | 85.075 | 134 | 20 | 0 | 1 | 134 | 1 | 134 | 9,91E-72 | 244 | 96 | BAC0105\|cueR/ybbI\|sp\|P0A9G4\|CUER_ECOL |
| 19278_chromome | cutE/lnt | *Phytobacter ursingii* | Pu-PT4a | | CDFFOJ_04344 | BAC0115\|cutE/lnt\|sp\|P23930\|LNT_ECOLI | 83.953 | 511 | 82 | 0 | 1 | 511 | 1 | 511 | 0 | 886 | 99 | BAC0115\|cutE/lnt\|sp\|P23930\|LNT_ECOLI |
| 19278_chromome | dsbA | *Phytobacter ursingii* | Pu-PT4a | | CDFFOJ_00521 | BAC0136\|dsbA\|sp\|P0AEG4\|DSBA_ECOLI | 81.25 | 208 | 38 | 1 | 1 | 207 | 1 | 208 | 5.45e-131 | 362 | 100 | BAC0136\|dsbA\|sp\|P0AEG4\|DSBA_ECOLI |
| 19278_chromome | dsbB | *Phytobacter ursingii* | Pu-PT4a | | CDFFOJ_03654 | BAC0137\|dsbB\|sp\|P0A6M2\|DSBB_ECOLI | 81.818 | 176 | 32 | 0 | 1 | 176 | 1 | 176 | 2.84e-111 | 310 | 100 | BAC0137\|dsbB\|sp\|P0A6M2\|DSBB_ECOLI |
| 19278_chromome | dsbC | *Phytobacter ursingii* | Pu-PT4a | | CDFFOJ_01348 | BAC0138\|dsbC\|sp\|P0AEG6\|DSBC_ECOLI | 81.435 | 237 | 43 | 1 | 1 | 237 | 1 | 236 | 4,50E-134 | 413 | 100 | BAC0138\|dsbC\|sp\|P0AEG6\|DSBC_ECOLI |
| 19278_chromome | emmdR | *Phytobacter ursingii* | Pu-PT4a | | CDFFOJ_02341 | BAC0146\|emmdR\|tr\|D5CJ69\|D5CJ69_ENTC | 89.542 | 459 | 48 | 0 | 1 | 459 | 1 | 459 | 0 | 825 | 99 | BAC0146\|emmdR\|tr\|D5CJ69\|D5CJ69_ENTCC |
| 19278_chromome | emrA | *Phytobacter ursingii* | Pu-PT4a | | CDFFOJ_01572 | BAC0147\|emrA\|sp\|P27303\|EMRA_ECOLI | 83.077 | 390 | 66 | 0 | 1 | 390 | 1 | 390 | 0 | 660 | 100 | BAC0147\|emrA\|sp\|P27303\|EMRA_ECOLI |
| 19278_chromome | emrB | *Phytobacter ursingii* | Pu-PT4a | | CDFFOJ_01571 | BAC0148\|emrB\|sp\|P0AEJ0\|EMRB_ECOLI | 93.426 | 502 | 33 | 0 | 1 | 502 | 1 | 502 | 0 | 937 | 98 | BAC0148\|emrB\|sp\|P0AEJ0\|EMRB_ECOLI |
| 19278_chromome | emrD | *Phytobacter ursingii* | Pu-PT4a | | CDFFOJ_00031 | BAC0149\|emrD\|sp\|P31442\|EMRD_ECOLI | 82.234 | 394 | 69 | 1 | 1 | 394 | 1 | 393 | 0 | 569 | 95 | BAC0149\|emrD\|sp\|P31442\|EMRD_ECOLI |
| 19278_chromome | emrR | *Phytobacter ursingii* | Pu-PT4a | | CDFFOJ_01573 | BAC0559\|emrR\|sp\|P0ACR9\|MPRA_ECOLI | 90.857 | 175 | 16 | 0 | 1 | 175 | 1 | 175 | 4.55e-121 | 334 | 99 | BAC0559\|emrR\|sp\|P0ACR9\|MPRA_ECOLI |
| 19278_chromome | fabI | *Phytobacter ursingii* | Pu-PT4a | | CDFFOJ_03186 | BAC0156\|fabI\|sp\|P0AEK4\|FABI_ECOLI | 93.893 | 262 | 16 | 0 | 1 | 262 | 1 | 262 | 0 | 510 | 100 | BAC0156\|fabI\|sp\|P0AEK4\|FABI_ECOLI |
| 19278_chromome | fieF/yiip | *Phytobacter ursingii* | Pu-PT4a | | CDFFOJ_00589 | BAC0167\|fieF/yiip\|sp\|P69380\|FIEF_ECOLI | 87.671 | 292 | 36 | 0 | 1 | 292 | 1 | 292 | 0 | 516 | 99 | BAC0167\|fieF/yiip\|sp\|P69380\|FIEF_ECOLI |
| 19278_chromome | glpF | *Phytobacter ursingii* | Pu-PT4a | | CDFFOJ_00602 | BAC0181\|glpF\|sp\|P0AER0\|GLPF_ECOLI | 89.362 | 282 | 29 | 1 | 1 | 282 | 1 | 281 | 0 | 515 | 100 | BAC0181\|glpF\|sp\|P0AER0\|GLPF_ECOLI |
| 19278_chromome | glpF | *Phytobacter ursingii* | Pu-PT4a | | CDFFOJ_01203 | BAC0181\|glpF\|sp\|P0AER0\|GLPF_ECOLI | 92.308 | 78 | 6 | 0 | 1 | 78 | 1 | 78 | 2,22E-31 | 147 | 96 | BAC0181\|glpF\|sp\|P0AER0\|GLPF_ECOLI |
| 19278_chromome | ibpA | *Phytobacter ursingii* | Pu-PT4a | | CDFFOJ_00018 | BAC0194\|ibpA\|sp\|P0C054\|IBPA_ECOLI | 94.161 | 137 | 8 | 0 | 1 | 137 | 1 | 137 | 1.9e-95 | 266 | 100 | BAC0194\|ibpA\|sp\|P0C054\|IBPA_ECOLI |
| 19278_chromome | ibpB | *Phytobacter ursingii* | Pu-PT4a | | CDFFOJ_00019 | BAC0195\|ibpB\|sp\|P0C058\|IBPB_ECOLI | 80.986 | 142 | 27 | 0 | 1 | 142 | 1 | 142 | 5,01E-70 | 243 | 100 | BAC0195\|ibpB\|sp\|P0C058\|IBPB_ECOLI |
| 19278_chromome | iclR | *Phytobacter ursingii* | Pu-PT4a | | CDFFOJ_05540 | BAC0196\|iclR\|sp\|P16528\|ICLR_ECOLI | 87.226 | 274 | 35 | 0 | 1 | 274 | 1 | 274 | 0 | 495 | 99 | BAC0196\|iclR\|sp\|P16528\|ICLR_ECOLI |
| 19278_chromome | kexD | *Phytobacter ursingii* | Pu-PT4a | | CDFFOJ_02866 | BAC0492\|kexD\|tr\|A6TA71\|A6TA71_KLEP7 | 86.307 | 1037 | 142 | 0 | 1 | 1037 | 1 | 1037 | 0 | 1838 | 99 | BAC0492\|kexD\|tr\|A6TA71\|A6TA71_KLEP7 |
| 19278_chromome | kpnE | *Phytobacter ursingii* | Pu-PT4a | | CDFFOJ_02993 | BAC0476\|kpnE\|tr\|C4X7Z3\|C4X7Z3_KLEPN | 80 | 120 | 24 | 0 | 1 | 120 | 1 | 120 | 4.06e-64 | 186 | 100 | BAC0476\|kpnE\|tr\|C4X7Z3\|C4X7Z3_KLEPN |
| 19278_chromome | kpnF | *Phytobacter ursingii* | Pu-PT4a | | CDFFOJ_02994 | BAC0477\|kpnF\|tr\|C4X7Z4\|C4X7Z4_KLEPN | 82.569 | 109 | 19 | 0 | 1 | 109 | 1 | 109 | 3.55e-61 | 177 | 100 | BAC0477\|kpnF\|tr\|C4X7Z4\|C4X7Z4_KLEPN |
| 19278_chromome | kpnO | *Phytobacter ursingii* | Pu-PT4a | | CDFFOJ_02009 | BAC0529\|kpnO\|tr\|C4XBC3\|C4XBC3_KLEPN | 81.067 | 375 | 59 | 3 | 1 | 373 | 1 | 365 | 0 | 602 | 100 | BAC0529\|kpnO\|tr\|C4XBC3\|C4XBC3_KLEPN |
| 19278_chromome | marA | *Phytobacter ursingii* | Pu-PT4a | | CDFFOJ_03075 | BAC0560\|marA\|sp\|P0ACH5\|MARA_ECOLI | 92.126 | 127 | 10 | 0 | 1 | 127 | 1 | 127 | 2,63E-71 | 245 | 100 | BAC0560\|marA\|sp\|P0ACH5\|MARA_ECOLI |
| 19278_chromome | marR | *Phytobacter ursingii* | Pu-PT4a | | CDFFOJ_03076 | BAC0561\|marR\|sp\|P27245\|MARR_ECOLI | 87.5 | 144 | 18 | 0 | 11 | 154 | 1 | 144 | 5,68E-79 | 266 | 94 | BAC0561\|marR\|sp\|P27245\|MARR_ECOLI |
| 19278_chromome | mdfA/cmr | *Phytobacter ursingii* | Pu-PT4a | | CDFFOJ_04154 | BAC0208\|mdfA/cmr\|sp\|P0AEY8\|MDFA_ECO | 86.308 | 409 | 56 | 0 | 1 | 409 | 1 | 409 | 0 | 713 | 99 | BAC0208\|mdfA/cmr\|sp\|P0AEY8\|MDFA_ECOL |
| 19278_chromome | mdtB/yegN | *Phytobacter ursingii* | Pu-PT4a | | CDFFOJ_02120 | BAC0211\|mdtB/yegN\|sp\|P76398\|MDTB_ECO | 89.904 | 1040 | 105 | 0 | 1 | 1040 | 1 | 1040 | 0 | 1832 | 100 | BAC0211\|mdtB/yegN\|sp\|P76398\|MDTB_ECOL |
| 19278_chromome | mdtC/yegO | *Phytobacter ursingii* | Pu-PT4a | | CDFFOJ_02119 | BAC0212\|mdtC/yegO\|sp\|P76399\|MDTC_ECO | 89.951 | 1025 | 103 | 0 | 1 | 1025 | 1 | 1025 | 0 | 1828 | 100 | BAC0212\|mdtC/yegO\|sp\|P76399\|MDTC_ECO |
| 19278_chromome | mdtG/yceE | *Phytobacter ursingii* | Pu-PT4a | | CDFFOJ_02475 | BAC0215\|mdtG/yceE\|sp\|P25744\|MDTG_ECO | 84.328 | 402 | 60 | 1 | 2 | 403 | 5 | 403 | 0 | 660 | 98 | BAC0215\|mdtG/yceE\|sp\|P25744\|MDTG_ECO |
| 19278_chromome | mdtK/ydhE | *Phytobacter ursingii* | Pu-PT4a | | CDFFOJ_02768 | BAC0218\|mdtK/ydhE\|sp\|P37340\|MDTK_ECO | 88.84 | 457 | 51 | 0 | 1 | 457 | 1 | 457 | 0 | 810 | 100 | BAC0218\|mdtK/ydhE\|sp\|P37340\|MDTK_ECOL |
| 19278_chromome | mgtA | *Phytobacter ursingii* | Pu-PT4a | | CDFFOJ_05300 | BAC0087\|mgtA\|sp\|P0ABB8\|ATMA_ECOLI | 85.683 | 901 | 126 | 1 | 1 | 901 | 1 | 898 | 0 | 1607 | 100 | BAC0087\|mgtA\|sp\|P0ABB8\|ATMA_ECOLI |
| 19278_chromome | mntH/yfeP | *Phytobacter ursingii* | Pu-PT4a | | CDFFOJ_01860 | BAC0251\|mntH/yfeP\|sp\|P0A769\|MNTH_ECO | 89.563 | 412 | 43 | 0 | 1 | 412 | 1 | 412 | 0 | 728 | 100 | BAC0251\|mntH/yfeP\|sp\|P0A769\|MNTH_ECOL |
| 19278_chromome | mntP/yebN | *Phytobacter ursingii* | Pu-PT4a | | CDFFOJ_03754 | BAC0252\|mntP/yebN\|sp\|P76264\|MNTP_ECO | 84.409 | 186 | 29 | 0 | 1 | 186 | 1 | 186 | 3,61E-100 | 323 | 99 | BAC0252\|mntP/yebN\|sp\|P76264\|MNTP_ECO |
| 19278_chromome | mntR | *Phytobacter ursingii* | Pu-PT4a | | CDFFOJ_04199 | BAC0253\|mntR\|sp\|P0A9F1\|MNTR_ECOLI | 88.235 | 153 | 17 | 1 | 1 | 152 | 1 | 153 | 2.04e-93 | 263 | 97 | BAC0253\|mntR\|sp\|P0A9F1\|MNTR_ECOLI |
| 19278_chromome | modA | *Phytobacter ursingii* | Pu-PT4a | | CDFFOJ_04256 | BAC0609\|modA\|sp\|P37329\|MODA_ECOLI | 84.314 | 255 | 40 | 0 | 1 | 255 | 1 | 255 | 2,11E-145 | 443 | 99 | BAC0609\|modA\|sp\|P37329\|MODA_ECOLI |
| 19278_chromome | modB | *Phytobacter ursingii* | Pu-PT4a | | CDFFOJ_04255 | BAC0610\|modB\|sp\|P0AF01\|MODB_ECOLI | 92.576 | 229 | 17 | 0 | 1 | 229 | 1 | 229 | 1,09E-125 | 391 | 100 | BAC0610\|modB\|sp\|P0AF01\|MODB_ECOLI |
| 19278_chromome | modC | *Phytobacter ursingii* | Pu-PT4a | | CDFFOJ_04254 | BAC0611\|modC\|sp\|P09833\|MODC_ECOLI | 86.648 | 352 | 47 | 0 | 1 | 352 | 1 | 352 | 0 | 590 | 100 | BAC0611\|modC\|sp\|P09833\|MODC_ECOLI |
| 19278_chromome | ncrA | *Phytobacter ursingii* | Pu-PT4a | | CDFFOJ_01071 | BAC0698\|ncrA\|tr\|Q1KLR2\|Q1KLR2_SERMA | 82.407 | 432 | 76 | 0 | 1 | 432 | 1 | 432 | 0 | 718 | 100 | BAC0698\|ncrA\|tr\|Q1KLR2\|Q1KLR2_SERMA |
| 19278_chromome | ncrC | *Phytobacter ursingii* | Pu-PT4a | | CDFFOJ_01073 | BAC0265\|ncrC\|tr\|D5CKG5\|D5CKG5_ENTCC | 86.649 | 382 | 43 | 2 | 1 | 382 | 1 | 374 | 0 | 683 | 99 | BAC0265\|ncrC\|tr\|D5CKG5\|D5CKG5_ENTCC |
| 19278_chromome | nfsA | *Phytobacter ursingii* | Pu-PT4a | | CDFFOJ_04141 | BAC0540\|nfsA\|sp\|P17117\|NFSA_ECOLI | 82.083 | 240 | 43 | 0 | 1 | 240 | 1 | 240 | 1,55E-129 | 402 | 100 | BAC0540\|nfsA\|sp\|P17117\|NFSA_ECOLI |
| 19278_chromome | nikA | *Phytobacter ursingii* | Pu-PT4a | | CDFFOJ_00332 | BAC0270\|nikA\|sp\|P33590\|NIKA_ECOLI | 81.071 | 523 | 99 | 0 | 1 | 523 | 2 | 524 | 0 | 896 | 100 | BAC0270\|nikA\|sp\|P33590\|NIKA_ECOLI |
| 19278_chromome | nikB | *Phytobacter ursingii* | Pu-PT4a | | CDFFOJ_00331 | BAC0271\|nikB\|sp\|P33591\|NIKB_ECOLI | 83.758 | 314 | 51 | 0 | 1 | 314 | 1 | 314 | 0 | 548 | 100 | BAC0271\|nikB\|sp\|P33591\|NIKB_ECOLI |
| 19278_chromome | nikC | *Phytobacter ursingii* | Pu-PT4a | | CDFFOJ_00330 | BAC0272\|nikC\|sp\|P0AFA9\|NIKC_ECOLI | 84.477 | 277 | 43 | 0 | 1 | 277 | 1 | 277 | 2,11E-146 | 447 | 100 | BAC0272\|nikC\|sp\|P0AFA9\|NIKC_ECOLI |
| 19278_chromome | nikR | *Phytobacter ursingii* | Pu-PT4a | | CDFFOJ_00327 | BAC0275\|nikR\|sp\|P0A6Z6\|NIKR_ECOLI | 85.606 | 132 | 19 | 0 | 1 | 132 | 1 | 132 | 6.87e-72 | 207 | 89 | BAC0275\|nikR\|sp\|P0A6Z6\|NIKR_ECOLI |
| 19278_chromome | nirB | *Phytobacter ursingii* | Pu-PT4a | | CDFFOJ_01072 | BAC0277\|nirB\|tr\|Q6RUG2\|Q6RUG2_KLEOX | 85.393 | 89 | 13 | 0 | 1 | 89 | 1 | 89 | 6,43E-39 | 158 | 100 | BAC0277\|nirB\|tr\|Q6RUG2\|Q6RUG2_KLEOX |
| 19278_chromome | ostA/lptD | *Phytobacter ursingii* | Pu-PT4a | | CDFFOJ_05097 | BAC0296\|ostA/lptD\|sp\|P31554\|LPTD_ECOLI | 82.015 | 784 | 137 | 3 | 9 | 788 | 1 | 784 | 0 | 1363 | 99 | BAC0296\|ostA/lptD\|sp\|P31554\|LPTD_ECOLI |
| 19278_chromome | oxyRkp | *Phytobacter ursingii* | Pu-PT4a | | CDFFOJ_00633 | BAC0536\|oxyRkp\|tr\|C4WZN6\|C4WZN6_KLE | 97.705 | 305 | 7 | 0 | 1 | 305 | 1 | 305 | 0 | 611 | 100 | BAC0536\|oxyRkp\|tr\|C4WZN6\|C4WZN6_KLEP |
| 19278_chromome | phoB | *Phytobacter ursingii* | Pu-PT4a | | CDFFOJ_02612 | BAC0530\|phoB\|tr\|C4X6T6\|C4X6T6_KLEPN | 90.541 | 222 | 21 | 0 | 1 | 222 | 15 | 236 | 3,08E-135 | 415 | 99 | BAC0530\|phoB\|tr\|C4X6T6\|C4X6T6_KLEPN |
| 19278_chromome | phoR | *Phytobacter ursingii* | Pu-PT4a | | CDFFOJ_02611 | BAC0531\|phoR\|tr\|C4X6T5\|C4X6T5_KLEPN | 81.172 | 478 | 89 | 1 | 1 | 477 | 5 | 482 | 0 | 823 | 99 | BAC0531\|phoR\|tr\|C4X6T5\|C4X6T5_KLEPN |
| 19278_chromome | pitA | *Phytobacter ursingii* | Pu-PT4a | | CDFFOJ_00298 | BAC0312\|pitA\|sp\|P0AFJ7\|PITA_ECOLI | 85.772 | 499 | 70 | 1 | 1 | 498 | 1 | 499 | 0 | 848 | 100 | BAC0312\|pitA\|sp\|P0AFJ7\|PITA_ECOLI |
| 19278_chromome | pstA | *Phytobacter ursingii* | Pu-PT4a | | CDFFOJ_05587 | BAC0315\|pstA\|sp\|P07654\|PSTA_ECOLI | 91.186 | 295 | 26 | 0 | 1 | 295 | 1 | 295 | 0 | 541 | 100 | BAC0315\|pstA\|sp\|P07654\|PSTA_ECOLI |
| 19278_chromome | pstB | *Phytobacter ursingii* | Pu-PT4a | | CDFFOJ_05588 | BAC0316\|pstB\|sp\|P0AAH0\|PSTB_ECOLI | 97.276 | 257 | 7 | 0 | 1 | 257 | 1 | 257 | 0 | 526 | 100 | BAC0316\|pstB\|sp\|P0AAH0\|PSTB_ECOLI |
| 19278_chromome | pstC | *Phytobacter ursingii* | Pu-PT4a | | CDFFOJ_05586 | BAC0317\|pstC\|sp\|P0AGH8\|PSTC_ECOLI | 94.671 | 319 | 17 | 0 | 1 | 319 | 1 | 319 | 0 | 593 | 100 | BAC0317\|pstC\|sp\|P0AGH8\|PSTC_ECOLI |
| 19278_chromome | pstS | *Phytobacter ursingii* | Pu-PT4a | | CDFFOJ_05585 | BAC0318\|pstS\|sp\|P0AG82\|PSTS_ECOLI | 87.861 | 346 | 42 | 0 | 1 | 346 | 1 | 346 | 0 | 602 | 100 | BAC0318\|pstS\|sp\|P0AG82\|PSTS_ECOLI |
| 19278_chromome | rcnR/yohL | *Phytobacter ursingii* | Pu-PT4a | | CDFFOJ_01703 | BAC0332\|rcnR/yohL\|sp\|P64530\|RCNR_ECO | 87.778 | 90 | 11 | 0 | 1 | 90 | 1 | 90 | 2,35E-39 | 161 | 100 | BAC0332\|rcnR/yohL\|sp\|P64530\|RCNR_ECOL |
| 19278_chromome | robA | *Phytobacter ursingii* | Pu-PT4a | | CDFFOJ_05160 | BAC0334\|robA\|sp\|P0ACI0\|ROB_ECOLI | 82.007 | 289 | 52 | 0 | 1 | 289 | 1 | 289 | 0 | 498 | 100 | BAC0334\|robA\|sp\|P0ACI0\|ROB_ECOLI |
| 19278_chromome | rpoS | *Phytobacter ursingii* | Pu-PT4a | | CDFFOJ_01488 | BAC0335\|rpoS\|sp\|P35540\|RPOS_SHIFL | 98.788 | 330 | 4 | 0 | 1 | 330 | 1 | 330 | 0 | 652 | 100 | BAC0335\|rpoS\|sp\|P35540\|RPOS_SHIFL |
| 19278_chromome | smdA | *Phytobacter ursingii* | Pu-PT4a | | CDFFOJ_04836 | BAC0353\|smdA\|tr\|A7VN01\|A7VN01_SERMA | 81.431 | 587 | 109 | 0 | 1 | 587 | 1 | 587 | 0 | 954 | 100 | BAC0353\|smdA\|tr\|A7VN01\|A7VN01_SERMA |
| 19278_chromome | sodA | *Phytobacter ursingii* | Pu-PT4a | | CDFFOJ_00582 | BAC0368\|sodA\|sp\|P00448\|SODM_ECOLI | 97.087 | 206 | 6 | 0 | 1 | 206 | 1 | 206 | 1,32E-136 | 417 | 100 | BAC0368\|sodA\|sp\|P00448\|SODM_ECOLI |
| 19278_chromome | sodB | *Phytobacter ursingii* | Pu-PT4a | | CDFFOJ_02780 | BAC0707\|sodB\|sp\|P0AGD3\|SODF_ECOLI | 90.674 | 193 | 18 | 0 | 1 | 193 | 1 | 193 | 4.61e-133 | 366 | 100 | BAC0707\|sodB\|sp\|P0AGD3\|SODF_ECOLI |
| 19278_chromome | soxR | *Phytobacter ursingii* | Pu-PT4a | | CDFFOJ_05472 | BAC0370\|soxR\|sp\|P0ACS2\|SOXR_ECOLI | 90.132 | 152 | 15 | 0 | 1 | 152 | 1 | 152 | 3.24e-102 | 285 | 100 | BAC0370\|soxR\|sp\|P0ACS2\|SOXR_ECOLI |
| 19278_chromome | soxS | *Phytobacter ursingii* | Pu-PT4a | | CDFFOJ_05473 | BAC0371\|soxS\|sp\|P0A9E2\|SOXS_ECOLI | 90.476 | 105 | 10 | 0 | 1 | 105 | 1 | 105 | 4.9e-69 | 197 | 98 | BAC0371\|soxS\|sp\|P0A9E2\|SOXS_ECOLI |
| 19278_chromome | sugE | *Phytobacter ursingii* | Pu-PT4a | | CDFFOJ_05415 | BAC0378\|sugE\|sp\|P69937\|SUGE_ECOLI | 87.5 | 104 | 13 | 0 | 1 | 104 | 1 | 104 | 2.53e-59 | 172 | 99 | BAC0378\|sugE\|sp\|P69937\|SUGE_ECOLI |
| 19278_chromome | tolC | *Phytobacter ursingii* | Pu-PT4a | | CDFFOJ_01120 | BAC0393\|tolC\|sp\|P02930\|TOLC_ECOLI | 86.777 | 484 | 60 | 2 | 1 | 480 | 1 | 484 | 0 | 823 | 99 | BAC0393\|tolC\|sp\|P02930\|TOLC_ECOLI |
| 19278_chromome | ychH | *Phytobacter ursingii* | Pu-PT4a | | CDFFOJ_03500 | BAC0434\|ychH\|sp\|P0AB49\|YCHH_ECOLI | 86.957 | 92 | 11 | 1 | 1 | 91 | 1 | 92 | 1,89E-30 | 139 | 100 | BAC0434\|ychH\|sp\|P0AB49\|YCHH_ECOLI |
| 19278_chromome | yieF | *Phytobacter ursingii* | Pu-PT4a | | CDFFOJ_05594 | BAC0541\|yieF\|sp\|P0AGE6\|YIEF_ECOLI | 83.422 | 187 | 31 | 0 | 1 | 187 | 1 | 187 | 8,88E-103 | 327 | 99 | BAC0541\|yieF\|sp\|P0AGE6\|YIEF_ECOLI |
| 19278_chromome | zntR/yhdM | *Phytobacter ursingii* | Pu-PT4a | | CDFFOJ_00786 | BAC0462\|zntR/yhdM\|sp\|P0ACS5\|ZNTR_ECO | 86.429 | 140 | 19 | 0 | 1 | 140 | 1 | 140 | 8.27e-91 | 255 | 99 | BAC0462\|zntR/yhdM\|sp\|P0ACS5\|ZNTR_ECO |
| 19278_chromome | znuB/yebI | *Phytobacter ursingii* | Pu-PT4a | | CDFFOJ_03798 | BAC0464\|znuB/yebI\|sp\|P39832\|ZNUB_ECOL | 92.337 | 261 | 20 | 0 | 1 | 261 | 1 | 261 | 7,69E-158 | 475 | 100 | BAC0464\|znuB/yebI\|sp\|P39832\|ZNUB_ECOLI |
| 19278_chromome | znuC/yebM | *Phytobacter ursingii* | Pu-PT4a | | CDFFOJ_03797 | BAC0465\|znuC/yebM\|sp\|P0A9X1\|ZNUC_EC | 88 | 250 | 30 | 0 | 1 | 250 | 1 | 250 | 6,78E-149 | 449 | 99 | BAC0465\|znuC/yebM\|sp\|P0A9X1\|ZNUC_ECO |
| 19278_chromome | zraR/hydH | *Phytobacter ursingii* | Pu-PT4a | | CDFFOJ_00509 | BAC0467\|zraR/hydH\|sp\|P14375\|ZRAR_ECO | 82.432 | 444 | 74 | 2 | 1 | 443 | 1 | 441 | 0 | 736 | 100 | BAC0467\|zraR/hydH\|sp\|P14375\|ZRAR_ECOL |
| 19278_chromome | zupT/ygiE | *Phytobacter ursingii* | Pu-PT4a | | CDFFOJ_01116 | BAC0469\|zupT/ygiE\|sp\|P0A8H3\|ZUPT_ECO | 88.803 | 259 | 27 | 1 | 1 | 259 | 1 | 257 | 1,59E-140 | 431 | 100 | BAC0469\|zupT/ygiE\|sp\|P0A8H3\|ZUPT_ECOL |
| 19278_chromome | zur/yjbK | *Phytobacter ursingii* | Pu-PT4a | | CDFFOJ_05490 | BAC0470\|zur/yjbK\|sp\|P0AC51\|ZUR_ECOLI | 88.304 | 171 | 20 | 0 | 1 | 171 | 1 | 171 | 1.9e-114 | 317 | 100 | BAC0470\|zur/yjbK\|sp\|P0AC51\|ZUR_ECOLI |
| 19278_plasmid_1 | merA | *Phytobacter ursingii* | Pu-PT4a | 4 | BBDKDN_0092 | sp\|P94702\|MERA_ENTAG | 99.643 | 561 | 2 | 0 | 1 | 561 | 1 | 561 | 0 | 1133 | 100 | sp\|P94702\|MERA_ENTAG |
| 19278_plasmid_1 | merA | *Phytobacter ursingii* | Pu-PT4a | 4 | BBDKDN_0173 | sp\|P94702\|MERA_ENTAG | 99.643 | 561 | 2 | 0 | 1 | 561 | 1 | 561 | 0 | 1133 | 100 | sp\|P94702\|MERA_ENTAG |
| 19278_plasmid_1 | merC | *Phytobacter ursingii* | Pu-PT4a | 4 | BBDKDN_0091 | BAC0664\|merC\|tr\|O66048\|O66048_PSEST | 80.142 | 141 | 28 | 0 | 1 | 141 | 1 | 141 | 2,01E-63 | 226 | 100 | BAC0664\|merC\|tr\|O66048\|O66048_PSEST |
| 19278_plasmid_1 | merC | *Phytobacter ursingii* | Pu-PT4a | 4 | BBDKDN_0172 | BAC0664\|merC\|tr\|O66048\|O66048_PSEST | 80.142 | 141 | 28 | 0 | 1 | 141 | 1 | 141 | 2,01E-63 | 226 | 100 | BAC0664\|merC\|tr\|O66048\|O66048_PSEST |
| 19278_plasmid_1 | merD | *Phytobacter ursingii* | Pu-PT4a | 4 | BBDKDN_0093 | sp\|P0A2Q7\|MERD_ENTAG | 100 | 121 | 0 | 0 | 1 | 121 | 1 | 121 | 1.72e-83 | 235 | 100 | sp\|P0A2Q7\|MERD_ENTAG |
| 19278_plasmid_1 | merD | *Phytobacter ursingii* | Pu-PT4a | 4 | BBDKDN_0174 | sp\|P0A2Q7\|MERD_ENTAG | 100 | 121 | 0 | 0 | 1 | 121 | 1 | 121 | 1.72e-83 | 235 | 100 | sp\|P0A2Q7\|MERD_ENTAG |
| 19278_plasmid_1 | merE | *Phytobacter ursingii* | Pu-PT4a | 4 | BBDKDN_0094 | BAC0672\|merE\|tr\|Q79BE4\|Q79BE4_PSEST | 96.154 | 78 | 3 | 0 | 1 | 78 | 1 | 78 | 2,00E-51 | 150 | 100 | BAC0672\|merE\|tr\|Q79BE4\|Q79BE4_PSEST |
| 19278_plasmid_1 | merE | *Phytobacter ursingii* | Pu-PT4a | 4 | BBDKDN_0175 | BAC0672\|merE\|tr\|Q79BE4\|Q79BE4_PSEST | 96.154 | 78 | 3 | 0 | 1 | 78 | 1 | 78 | 2,00E-51 | 150 | 100 | BAC0672\|merE\|tr\|Q79BE4\|Q79BE4_PSEST |
| 19278_plasmid_1 | merP | *Phytobacter ursingii* | Pu-PT4a | 4 | BBDKDN_0090 | sp\|P0A218\|MERP_ENTCL | 100 | 91 | 0 | 0 | 1 | 91 | 1 | 91 | 9,90E-49 | 182 | 100 | sp\|P0A218\|MERP_ENTCL |
| 19278_plasmid_1 | merP | *Phytobacter ursingii* | Pu-PT4a | 4 | BBDKDN_0171 | sp\|P0A218\|MERP_ENTCL | 100 | 91 | 0 | 0 | 1 | 91 | 1 | 91 | 9,90E-49 | 182 | 100 | sp\|P0A218\|MERP_ENTCL |
| 19278_plasmid_1 | merR | *Phytobacter ursingii* | Pu-PT4a | 4 | BBDKDN_0088 | BAC0689\|merR\|tr\|Q934S8\|Q934S8_THIFE | 88.742 | 151 | 17 | 0 | 1 | 151 | 1 | 151 | 1.76e-98 | 275 | 100 | BAC0689\|merR\|tr\|Q934S8\|Q934S8_THIFE |
| 19278_plasmid_1 | merR | *Phytobacter ursingii* | Pu-PT4a | 4 | BBDKDN_0169 | BAC0689\|merR\|tr\|Q934S8\|Q934S8_THIFE | 88.742 | 151 | 17 | 0 | 1 | 151 | 1 | 151 | 1.76e-98 | 275 | 100 | BAC0689\|merR\|tr\|Q934S8\|Q934S8_THIFE |

| | | | | | | | | | | | | | | | | | | |
|---|---|---|---|---|---|---|---|---|---|---|---|---|---|---|---|---|---|---|
| 19278_plasmid_1 | merT | *Phytobacter ursingii* | Pu-PT4a | 4 | BBDKDN_0089 | sp\|P94700\|MERT_ENTAG | 100 | 120 | 0 | 0 | 2 | 121 | 7 | 126 | 2.75e-84 | 237 | 99 | sp\|P94700\|MERT_ENTAG |
| 19278_plasmid_1 | merT | *Phytobacter ursingii* | Pu-PT4a | 4 | BBDKDN_0170 | sp\|P94700\|MERT_ENTAG | 100 | 120 | 0 | 0 | 2 | 121 | 7 | 126 | 2.75e-84 | 237 | 99 | sp\|P94700\|MERT_ENTAG |
| 19278_plasmid_1 | pcoA | *Phytobacter ursingii* | Pu-PT4a | 4 | BBDKDN_0014 | BAC0303\|pcoA\|sp\|Q47452\|PCOA_ECOLX | 100 | 605 | 0 | 0 | 1 | 605 | 1 | 605 | 0 | 1255 | 100 | BAC0303\|pcoA\|sp\|Q47452\|PCOA_ECOLX |
| 19278_plasmid_1 | pcoA | *Phytobacter ursingii* | Pu-PT4a | 4 | BBDKDN_0239 | BAC0303\|pcoA\|sp\|Q47452\|PCOA_ECOLX | 100 | 605 | 0 | 0 | 1 | 605 | 1 | 605 | 0 | 1255 | 100 | BAC0303\|pcoA\|sp\|Q47452\|PCOA_ECOLX |
| 19278_plasmid_1 | pcoB | *Phytobacter ursingii* | Pu-PT4a | 4 | BBDKDN_0013 | BAC0304\|pcoB\|sp\|Q47453\|PCOB_ECOLX | 99.662 | 296 | 1 | 0 | 3 | 298 | 1 | 296 | 0 | 608 | 99 | BAC0304\|pcoB\|sp\|Q47453\|PCOB_ECOLX |
| 19278_plasmid_1 | pcoB | *Phytobacter ursingii* | Pu-PT4a | 4 | BBDKDN_0238 | BAC0304\|pcoB\|sp\|Q47453\|PCOB_ECOLX | 99.662 | 296 | 1 | 0 | 3 | 298 | 1 | 296 | 0 | 608 | 99 | BAC0304\|pcoB\|sp\|Q47453\|PCOB_ECOLX |
| 19278_plasmid_1 | pcoC | *Phytobacter ursingii* | Pu-PT4a | 4 | BBDKDN_0012 | BAC0305\|pcoC\|sp\|Q47454\|PCOC_ECOLX | 100 | 126 | 0 | 0 | 1 | 126 | 1 | 126 | 1,04E-75 | 256 | 100 | BAC0305\|pcoC\|sp\|Q47454\|PCOC_ECOLX |
| 19278_plasmid_1 | pcoC | *Phytobacter ursingii* | Pu-PT4a | 4 | BBDKDN_0237 | BAC0305\|pcoC\|sp\|Q47454\|PCOC_ECOLX | 100 | 126 | 0 | 0 | 1 | 126 | 1 | 126 | 1,04E-75 | 256 | 100 | BAC0305\|pcoC\|sp\|Q47454\|PCOC_ECOLX |
| 19278_plasmid_1 | pcoD | *Phytobacter ursingii* | Pu-PT4a | 4 | BBDKDN_0011 | BAC0306\|pcoD\|sp\|Q47455\|PCOD_ECOLX | 100 | 309 | 0 | 0 | 1 | 309 | 1 | 309 | 0 | 612 | 100 | BAC0306\|pcoD\|sp\|Q47455\|PCOD_ECOLX |
| 19278_plasmid_1 | pcoD | *Phytobacter ursingii* | Pu-PT4a | 4 | BBDKDN_0236 | BAC0306\|pcoD\|sp\|Q47455\|PCOD_ECOLX | 100 | 309 | 0 | 0 | 1 | 309 | 1 | 309 | 0 | 612 | 100 | BAC0306\|pcoD\|sp\|Q47455\|PCOD_ECOLX |
| 19278_plasmid_1 | pcoE | *Phytobacter ursingii* | Pu-PT4a | 4 | BBDKDN_0008 | BAC0307\|pcoE\|sp\|Q47459\|PCOE_ECOLX | 90.972 | 144 | 13 | 0 | 1 | 144 | 1 | 144 | 1.94e-83 | 237 | 100 | BAC0307\|pcoE\|sp\|Q47459\|PCOE_ECOLX |
| 19278_plasmid_1 | pcoE | *Phytobacter ursingii* | Pu-PT4a | 4 | BBDKDN_0233 | BAC0307\|pcoE\|sp\|Q47459\|PCOE_ECOLX | 90.972 | 144 | 13 | 0 | 1 | 144 | 1 | 144 | 1.94e-83 | 237 | 100 | BAC0307\|pcoE\|sp\|Q47459\|PCOE_ECOLX |
| 19278_plasmid_1 | pcoR | *Phytobacter ursingii* | Pu-PT4a | 4 | BBDKDN_0010 | BAC0308\|pcoR\|sp\|Q47456\|PCOR_ECOLX | 100 | 226 | 0 | 0 | 1 | 226 | 1 | 226 | 6,75E-153 | 457 | 100 | BAC0308\|pcoR\|sp\|Q47456\|PCOR_ECOLX |
| 19278_plasmid_1 | pcoR | *Phytobacter ursingii* | Pu-PT4a | 4 | BBDKDN_0235 | BAC0308\|pcoR\|sp\|Q47456\|PCOR_ECOLX | 100 | 226 | 0 | 0 | 1 | 226 | 1 | 226 | 6,75E-153 | 457 | 100 | BAC0308\|pcoR\|sp\|Q47456\|PCOR_ECOLX |
| 19278_plasmid_1 | pcoS | *Phytobacter ursingii* | Pu-PT4a | 4 | BBDKDN_0009 | BAC0309\|pcoS\|sp\|Q47457\|PCOS_ECOLX | 98.712 | 466 | 6 | 0 | 1 | 466 | 1 | 466 | 0 | 945 | 100 | BAC0309\|pcoS\|sp\|Q47457\|PCOS_ECOLX |
| 19278_plasmid_1 | pcoS | *Phytobacter ursingii* | Pu-PT4a | 4 | BBDKDN_0234 | BAC0309\|pcoS\|sp\|Q47457\|PCOS_ECOLX | 98.712 | 466 | 6 | 0 | 1 | 466 | 1 | 466 | 0 | 945 | 100 | BAC0309\|pcoS\|sp\|Q47457\|PCOS_ECOLX |
| 19278_plasmid_1 | qacEdelta1 | *Phytobacter ursingii* | Pu-PT4a | 4 | BBDKDN_0146 | BAC0323\|qacEdelta1\|tr\|Q7BQY4\|Q7BQY4_P | 100 | 115 | 0 | 0 | 1 | 115 | 1 | 115 | 2,07E-61 | 219 | 100 | BAC0323\|qacEdelta1\|tr\|Q7BQY4\|Q7BQY4_PS |
| 19278_plasmid_1 | silA | *Phytobacter ursingii* | Pu-PT4a | 4 | BBDKDN_0021 | BAC0341\|silA\|sp\|Q9ZHC9\|SILA_SALTM | 99.141 | 1048 | 9 | 0 | 1 | 1048 | 1 | 1048 | 0 | 2103 | 100 | BAC0341\|silA\|sp\|Q9ZHC9\|SILA_SALTM |
| 19278_plasmid_1 | silA | *Phytobacter ursingii* | Pu-PT4a | 4 | BBDKDN_0246 | BAC0341\|silA\|sp\|Q9ZHC9\|SILA_SALTM | 99.141 | 1048 | 9 | 0 | 1 | 1048 | 1 | 1048 | 0 | 2103 | 100 | BAC0341\|silA\|sp\|Q9ZHC9\|SILA_SALTM |
| 19278_plasmid_1 | silB | *Phytobacter ursingii* | Pu-PT4a | 4 | BBDKDN_0022 | BAC0342\|silB\|sp\|Q9ZHD0\|SILB_SALTM | 96.047 | 430 | 17 | 0 | 1 | 430 | 1 | 430 | 0 | 857 | 100 | BAC0342\|silB\|sp\|Q9ZHD0\|SILB_SALTM |
| 19278_plasmid_1 | silB | *Phytobacter ursingii* | Pu-PT4a | 4 | BBDKDN_0247 | BAC0342\|silB\|sp\|Q9ZHD0\|SILB_SALTM | 96.047 | 430 | 17 | 0 | 1 | 430 | 1 | 430 | 0 | 857 | 100 | BAC0342\|silB\|sp\|Q9ZHD0\|SILB_SALTM |
| 19278_plasmid_1 | silC | *Phytobacter ursingii* | Pu-PT4a | 4 | BBDKDN_0024 | BAC0343\|silC\|sp\|Q9ZHD2\|SILC_SALTM | 96.746 | 461 | 15 | 0 | 1 | 461 | 1 | 461 | 0 | 908 | 100 | BAC0343\|silC\|sp\|Q9ZHD2\|SILC_SALTM |
| 19278_plasmid_1 | silC | *Phytobacter ursingii* | Pu-PT4a | 4 | BBDKDN_0249 | BAC0343\|silC\|sp\|Q9ZHD2\|SILC_SALTM | 96.746 | 461 | 15 | 0 | 1 | 461 | 1 | 461 | 0 | 908 | 100 | BAC0343\|silC\|sp\|Q9ZHD2\|SILC_SALTM |
| 19278_plasmid_1 | silE | *Phytobacter ursingii* | Pu-PT4a | 4 | BBDKDN_0027 | BAC0344\|silE\|sp\|Q9Z4N3\|SILE_SALTM | 86.014 | 143 | 20 | 0 | 1 | 143 | 1 | 143 | 3,92E-72 | 248 | 100 | BAC0344\|silE\|sp\|Q9Z4N3\|SILE_SALTM |
| 19278_plasmid_1 | silE | *Phytobacter ursingii* | Pu-PT4a | 4 | BBDKDN_0252 | BAC0344\|silE\|sp\|Q9Z4N3\|SILE_SALTM | 86.014 | 143 | 20 | 0 | 1 | 143 | 1 | 143 | 3,92E-72 | 248 | 100 | BAC0344\|silE\|sp\|Q9Z4N3\|SILE_SALTM |
| 19278_plasmid_1 | silF | *Phytobacter ursingii* | Pu-PT4a | 4 | BBDKDN_0023 | tr\|R4WBT7\|R4WBT7_KLEPN | 97.436 | 117 | 3 | 0 | 1 | 117 | 1 | 117 | 1.37e-82 | 232 | 100 | tr\|R4WBT7\|R4WBT7_KLEPN |
| 19278_plasmid_1 | silF | *Phytobacter ursingii* | Pu-PT4a | 4 | BBDKDN_0248 | tr\|R4WBT7\|R4WBT7_KLEPN | 97.436 | 117 | 3 | 0 | 1 | 117 | 1 | 117 | 1.37e-82 | 232 | 100 | tr\|R4WBT7\|R4WBT7_KLEPN |
| 19278_plasmid_1 | silP | *Phytobacter ursingii* | Pu-PT4a | 4 | BBDKDN_0019 | BAC0346\|silP\|sp\|Q9ZHC7\|SILP_SALTM | 98.403 | 814 | 12 | 1 | 1 | 813 | 11 | 824 | 0 | 1629 | 100 | BAC0346\|silP\|sp\|Q9ZHC7\|SILP_SALTM |
| 19278_plasmid_1 | silP | *Phytobacter ursingii* | Pu-PT4a | 4 | BBDKDN_0244 | BAC0346\|silP\|sp\|Q9ZHC7\|SILP_SALTM | 98.403 | 814 | 12 | 1 | 1 | 813 | 11 | 824 | 0 | 1629 | 100 | BAC0346\|silP\|sp\|Q9ZHC7\|SILP_SALTM |
| 19278_plasmid_1 | silR | *Phytobacter ursingii* | Pu-PT4a | 4 | BBDKDN_0025 | BAC0347\|silR\|sp\|Q9ZHD3\|SILR_SALTM | 92.982 | 228 | 14 | 2 | 1 | 226 | 1 | 228 | 1,07E-136 | 419 | 100 | BAC0347\|silR\|sp\|Q9ZHD3\|SILR_SALTM |
| 19278_plasmid_1 | silR | *Phytobacter ursingii* | Pu-PT4a | 4 | BBDKDN_0250 | BAC0347\|silR\|sp\|Q9ZHD3\|SILR_SALTM | 92.982 | 228 | 14 | 2 | 1 | 226 | 1 | 228 | 1,07E-136 | 419 | 100 | BAC0347\|silR\|sp\|Q9ZHD3\|SILR_SALTM |
| 19278_plasmid_1 | silS | *Phytobacter ursingii* | Pu-PT4a | 4 | BBDKDN_0026 | BAC0348\|silS\|sp\|Q9ZHD4\|SILS_SALTM | 91.498 | 494 | 38 | 3 | 1 | 490 | 1 | 494 | 0 | 907 | 99 | BAC0348\|silS\|sp\|Q9ZHD4\|SILS_SALTM |
| 19278_plasmid_1 | silS | *Phytobacter ursingii* | Pu-PT4a | 4 | BBDKDN_0251 | BAC0348\|silS\|sp\|Q9ZHD4\|SILS_SALTM | 91.498 | 494 | 38 | 3 | 1 | 490 | 1 | 494 | 0 | 907 | 99 | BAC0348\|silS\|sp\|Q9ZHD4\|SILS_SALTM |
| 19278_plasmid_2 | merA | *Phytobacter ursingii* | Pu-PT4a | 4 | CEPKMC_0096 | sp\|P94702\|MERA_ENTAG | 99.643 | 561 | 2 | 0 | 1 | 561 | 1 | 561 | 0 | 1133 | 100 | sp\|P94702\|MERA_ENTAG |
| 19278_plasmid_2 | merC | *Phytobacter ursingii* | Pu-PT4a | 4 | CEPKMC_0095 | BAC0664\|merC\|tr\|O66048\|O66048_PSEST | 80.142 | 141 | 28 | 0 | 1 | 141 | 1 | 141 | 2,01E-63 | 226 | 100 | BAC0664\|merC\|tr\|O66048\|O66048_PSEST |
| 19278_plasmid_2 | merD | *Phytobacter ursingii* | Pu-PT4a | 4 | CEPKMC_0097 | sp\|P0A2Q7\|MERD_ENTAG | 100 | 121 | 0 | 0 | 1 | 121 | 1 | 121 | 1.72e-83 | 235 | 100 | sp\|P0A2Q7\|MERD_ENTAG |
| 19278_plasmid_2 | merE | *Phytobacter ursingii* | Pu-PT4a | 4 | CEPKMC_0098 | BAC0672\|merE\|tr\|Q79BE4\|Q79BE4_PSEST | 96.154 | 78 | 3 | 0 | 1 | 78 | 1 | 78 | 2,00E-51 | 150 | 100 | BAC0672\|merE\|tr\|Q79BE4\|Q79BE4_PSEST |
| 19278_plasmid_2 | merP | *Phytobacter ursingii* | Pu-PT4a | 4 | CEPKMC_0094 | sp\|P0A218\|MERP_ENTCL | 100 | 91 | 0 | 0 | 1 | 91 | 1 | 91 | 9,90E-49 | 182 | 100 | sp\|P0A218\|MERP_ENTCL |
| 19278_plasmid_2 | merR | *Phytobacter ursingii* | Pu-PT4a | 4 | CEPKMC_0092 | BAC0689\|merR\|tr\|Q934S8\|Q934S8_THIFE | 88.742 | 151 | 17 | 0 | 1 | 151 | 1 | 151 | 1.76e-98 | 275 | 100 | BAC0689\|merR\|tr\|Q934S8\|Q934S8_THIFE |
| 19278_plasmid_2 | merT | *Phytobacter ursingii* | Pu-PT4a | 4 | CEPKMC_0093 | sp\|P94700\|MERT_ENTAG | 100 | 120 | 0 | 0 | 2 | 121 | 7 | 126 | 2.75e-84 | 237 | 99 | sp\|P94700\|MERT_ENTAG |
| 19278_plasmid_2 | pcoA | *Phytobacter ursingii* | Pu-PT4a | 4 | CEPKMC_0019 | BAC0303\|pcoA\|sp\|Q47452\|PCOA_ECOLX | 99.587 | 242 | 1 | 0 | 1 | 242 | 364 | 605 | 9,69E-165 | 502 | 100 | BAC0303\|pcoA\|sp\|Q47452\|PCOA_ECOLX |
| 19278_plasmid_2 | pcoA | *Phytobacter ursingii* | Pu-PT4a | 4 | CEPKMC_0020 | BAC0303\|pcoA\|sp\|Q47452\|PCOA_ECOLX | 99.444 | 360 | 2 | 0 | 1 | 360 | 1 | 360 | 0 | 740 | 99 | BAC0303\|pcoA\|sp\|Q47452\|PCOA_ECOLX |
| 19278_plasmid_2 | pcoA | *Phytobacter ursingii* | Pu-PT4a | 4 | CEPKMC_0172 | BAC0303\|pcoA\|sp\|Q47452\|PCOA_ECOLX | 100 | 605 | 0 | 0 | 1 | 605 | 1 | 605 | 0 | 1255 | 100 | BAC0303\|pcoA\|sp\|Q47452\|PCOA_ECOLX |
| 19278_plasmid_2 | pcoB | *Phytobacter ursingii* | Pu-PT4a | 4 | CEPKMC_0018 | BAC0304\|pcoB\|sp\|Q47453\|PCOB_ECOLX | 99.662 | 296 | 1 | 0 | 1 | 296 | 1 | 296 | 0 | 607 | 100 | BAC0304\|pcoB\|sp\|Q47453\|PCOB_ECOLX |
| 19278_plasmid_2 | pcoB | *Phytobacter ursingii* | Pu-PT4a | 4 | CEPKMC_0171 | BAC0304\|pcoB\|sp\|Q47453\|PCOB_ECOLX | 99.662 | 296 | 1 | 0 | 1 | 296 | 1 | 296 | 0 | 607 | 100 | BAC0304\|pcoB\|sp\|Q47453\|PCOB_ECOLX |
| 19278_plasmid_2 | pcoC | *Phytobacter ursingii* | Pu-PT4a | 4 | CEPKMC_0017 | BAC0305\|pcoC\|sp\|Q47454\|PCOC_ECOLX | 100 | 126 | 0 | 0 | 1 | 126 | 1 | 126 | 1,04E-75 | 256 | 100 | BAC0305\|pcoC\|sp\|Q47454\|PCOC_ECOLX |
| 19278_plasmid_2 | pcoC | *Phytobacter ursingii* | Pu-PT4a | 4 | CEPKMC_0170 | BAC0305\|pcoC\|sp\|Q47454\|PCOC_ECOLX | 100 | 126 | 0 | 0 | 1 | 126 | 1 | 126 | 1,04E-75 | 256 | 100 | BAC0305\|pcoC\|sp\|Q47454\|PCOC_ECOLX |
| 19278_plasmid_2 | pcoD | *Phytobacter ursingii* | Pu-PT4a | 4 | CEPKMC_0016 | BAC0306\|pcoD\|sp\|Q47455\|PCOD_ECOLX | 100 | 309 | 0 | 0 | 1 | 309 | 1 | 309 | 0 | 612 | 100 | BAC0306\|pcoD\|sp\|Q47455\|PCOD_ECOLX |
| 19278_plasmid_2 | pcoD | *Phytobacter ursingii* | Pu-PT4a | 4 | CEPKMC_0169 | BAC0306\|pcoD\|sp\|Q47455\|PCOD_ECOLX | 100 | 309 | 0 | 0 | 1 | 309 | 1 | 309 | 0 | 612 | 100 | BAC0306\|pcoD\|sp\|Q47455\|PCOD_ECOLX |
| 19278_plasmid_2 | pcoE | *Phytobacter ursingii* | Pu-PT4a | 4 | CEPKMC_0013 | BAC0307\|pcoE\|sp\|Q47459\|PCOE_ECOLX | 90.972 | 144 | 13 | 0 | 1 | 144 | 1 | 144 | 1.94e-83 | 237 | 100 | BAC0307\|pcoE\|sp\|Q47459\|PCOE_ECOLX |
| 19278_plasmid_2 | pcoE | *Phytobacter ursingii* | Pu-PT4a | 4 | CEPKMC_0166 | BAC0307\|pcoE\|sp\|Q47459\|PCOE_ECOLX | 90.972 | 144 | 13 | 0 | 1 | 144 | 1 | 144 | 1.94e-83 | 237 | 100 | BAC0307\|pcoE\|sp\|Q47459\|PCOE_ECOLX |
| 19278_plasmid_2 | pcoR | *Phytobacter ursingii* | Pu-PT4a | 4 | CEPKMC_0015 | BAC0308\|pcoR\|sp\|Q47456\|PCOR_ECOLX | 100 | 226 | 0 | 0 | 1 | 226 | 1 | 226 | 6,75E-153 | 457 | 100 | BAC0308\|pcoR\|sp\|Q47456\|PCOR_ECOLX |
| 19278_plasmid_2 | pcoR | *Phytobacter ursingii* | Pu-PT4a | 4 | CEPKMC_0168 | BAC0308\|pcoR\|sp\|Q47456\|PCOR_ECOLX | 100 | 226 | 0 | 0 | 1 | 226 | 1 | 226 | 6,75E-153 | 457 | 100 | BAC0308\|pcoR\|sp\|Q47456\|PCOR_ECOLX |
| 19278_plasmid_2 | pcoS | *Phytobacter ursingii* | Pu-PT4a | 4 | CEPKMC_0014 | BAC0309\|pcoS\|sp\|Q47457\|PCOS_ECOLX | 98.712 | 466 | 6 | 0 | 1 | 466 | 1 | 466 | 0 | 945 | 100 | BAC0309\|pcoS\|sp\|Q47457\|PCOS_ECOLX |
| 19278_plasmid_2 | pcoS | *Phytobacter ursingii* | Pu-PT4a | 4 | CEPKMC_0167 | BAC0309\|pcoS\|sp\|Q47457\|PCOS_ECOLX | 98.712 | 466 | 6 | 0 | 1 | 466 | 1 | 466 | 0 | 945 | 100 | BAC0309\|pcoS\|sp\|Q47457\|PCOS_ECOLX |
| 19278_plasmid_2 | silA | *Phytobacter ursingii* | Pu-PT4a | 4 | CEPKMC_0027 | BAC0341\|silA\|sp\|Q9ZHC9\|SILA_SALTM | 99.141 | 1048 | 9 | 0 | 1 | 1048 | 1 | 1048 | 0 | 2103 | 100 | BAC0341\|silA\|sp\|Q9ZHC9\|SILA_SALTM |
| 19278_plasmid_2 | silA | *Phytobacter ursingii* | Pu-PT4a | 4 | CEPKMC_0179 | BAC0341\|silA\|sp\|Q9ZHC9\|SILA_SALTM | 99.037 | 935 | 9 | 0 | 6 | 940 | 114 | 1048 | 0 | 1869 | 99 | BAC0341\|silA\|sp\|Q9ZHC9\|SILA_SALTM |
| 19278_plasmid_2 | silA | *Phytobacter ursingii* | Pu-PT4a | 4 | CEPKMC_0180 | BAC0341\|silA\|sp\|Q9ZHC9\|SILA_SALTM | 100 | 101 | 0 | 0 | 1 | 101 | 1 | 101 | 3,08E-50 | 210 | 88 | BAC0341\|silA\|sp\|Q9ZHC9\|SILA_SALTM |
| 19278_plasmid_2 | silB | *Phytobacter ursingii* | Pu-PT4a | 4 | CEPKMC_0028 | BAC0342\|silB\|sp\|Q9ZHD0\|SILB_SALTM | 96.047 | 430 | 17 | 0 | 1 | 430 | 1 | 430 | 0 | 857 | 100 | BAC0342\|silB\|sp\|Q9ZHD0\|SILB_SALTM |
| 19278_plasmid_2 | silC | *Phytobacter ursingii* | Pu-PT4a | 4 | CEPKMC_0030 | BAC0343\|silC\|sp\|Q9ZHD2\|SILC_SALTM | 96.746 | 461 | 15 | 0 | 1 | 461 | 1 | 461 | 0 | 908 | 100 | BAC0343\|silC\|sp\|Q9ZHD2\|SILC_SALTM |
| 19278_plasmid_2 | silE | *Phytobacter ursingii* | Pu-PT4a | 4 | CEPKMC_0033 | BAC0344\|silE\|sp\|Q9Z4N3\|SILE_SALTM | 86.014 | 143 | 20 | 0 | 1 | 143 | 1 | 143 | 3,92E-72 | 248 | 100 | BAC0344\|silE\|sp\|Q9Z4N3\|SILE_SALTM |
| 19278_plasmid_2 | silF | *Phytobacter ursingii* | Pu-PT4a | 4 | CEPKMC_0029 | tr\|R4WBT7\|R4WBT7_KLEPN | 97.436 | 117 | 3 | 0 | 1 | 117 | 1 | 117 | 1.37e-82 | 232 | 100 | tr\|R4WBT7\|R4WBT7_KLEPN |
| 19278_plasmid_2 | silP | *Phytobacter ursingii* | Pu-PT4a | 4 | CEPKMC_0025 | BAC0346\|silP\|sp\|Q9ZHC7\|SILP_SALTM | 98.403 | 814 | 12 | 1 | 1 | 813 | 11 | 824 | 0 | 1629 | 100 | BAC0346\|silP\|sp\|Q9ZHC7\|SILP_SALTM |
| 19278_plasmid_2 | silP | *Phytobacter ursingii* | Pu-PT4a | 4 | CEPKMC_0177 | BAC0346\|silP\|sp\|Q9ZHC7\|SILP_SALTM | 98.403 | 814 | 12 | 1 | 1 | 813 | 11 | 824 | 0 | 1629 | 100 | BAC0346\|silP\|sp\|Q9ZHC7\|SILP_SALTM |
| 19278_plasmid_2 | silR | *Phytobacter ursingii* | Pu-PT4a | 4 | CEPKMC_0031 | BAC0347\|silR\|sp\|Q9ZHD3\|SILR_SALTM | 92.982 | 228 | 14 | 2 | 1 | 226 | 1 | 228 | 1,07E-136 | 419 | 100 | BAC0347\|silR\|sp\|Q9ZHD3\|SILR_SALTM |
| 19278_plasmid_2 | silS | *Phytobacter ursingii* | Pu-PT4a | 4 | CEPKMC_0032 | BAC0348\|silS\|sp\|Q9ZHD4\|SILS_SALTM | 91.498 | 494 | 38 | 3 | 1 | 490 | 1 | 494 | 0 | 907 | 99 | BAC0348\|silS\|sp\|Q9ZHD4\|SILS_SALTM |
| 19536_chromosome | acrA | *Phytobacter diazotrophicus* | Pd-PT2 | | ELBDOG_04084 | BAC0005\|acrA\|sp\|P0AE06\|ACRA_ECOLI | 84.171 | 398 | 62 | 1 | 1 | 398 | 1 | 397 | 0 | 642 | 100 | BAC0005\|acrA\|sp\|P0AE06\|ACRA_ECOLI |
| 19536_chromosome | acrB | *Phytobacter diazotrophicus* | Pd-PT2 | | ELBDOG_04085 | BAC0006\|acrB\|sp\|P31224\|ACRB_ECOLI | 89.323 | 1049 | 112 | 0 | 1 | 1049 | 1 | 1049 | 0 | 1909 | 100 | BAC0006\|acrB\|sp\|P31224\|ACRB_ECOLI |
| 19536_chromosome | acrD | *Phytobacter diazotrophicus* | Pd-PT2 | | ELBDOG_03282 | BAC0563\|acrD\|tr\|Q8ZN77\|Q8ZN77_SALTY | 90.821 | 1035 | 95 | 0 | 1 | 1035 | 1 | 1035 | 0 | 1950 | 99 | BAC0563\|acrD\|tr\|Q8ZN77\|Q8ZN77_SALTY |
| 19536_chromosome | actP/yjcG | *Phytobacter diazotrophicus* | Pd-PT2 | | ELBDOG_04903 | BAC0564\|actP/yjcG\|sp\|P32705\|ACTP_ECOL | 90.893 | 549 | 50 | 0 | 1 | 549 | 1 | 549 | 0 | 1010 | 100 | BAC0564\|actP/yjcG\|sp\|P32705\|ACTP_ECOLI |
| 19536_chromosome | arsB | *Phytobacter diazotrophicus* | Pd-PT2 | | ELBDOG_05426 | BAC0577\|arsB\|sp\|P74985\|ARSB_YEREN | 90.676 | 429 | 40 | 0 | 1 | 429 | 1 | 429 | 0 | 767 | 100 | BAC0577\|arsB\|sp\|P74985\|ARSB_YEREN |
| 19536_chromosome | arsC | *Phytobacter diazotrophicus* | Pd-PT2 | | ELBDOG_01519 | BAC0584\|arsC\|sp\|O50595\|ARSC_ACIMA | 92.199 | 141 | 11 | 0 | 1 | 141 | 1 | 141 | 1,37E-79 | 267 | 100 | BAC0584\|arsC\|sp\|O50595\|ARSC_ACIMA |
| 19536_chromosome | arsC | *Phytobacter diazotrophicus* | Pd-PT2 | | ELBDOG_05427 | BAC0584\|arsC\|sp\|O50595\|ARSC_ACIMA | 83.688 | 141 | 23 | 0 | 1 | 141 | 1 | 141 | 8.91e-92 | 258 | 100 | BAC0584\|arsC\|sp\|O50595\|ARSC_ACIMA |
| 19536_chromosome | arsH | *Phytobacter diazotrophicus* | Pd-PT2 | | ELBDOG_05424 | BAC0034\|arsH\|tr\|E8PS81\|E8PS81_YERPE | 91.81 | 232 | 19 | 0 | 1 | 232 | 1 | 232 | 2.06e-164 | 449 | 100 | BAC0034\|arsH\|tr\|E8PS81\|E8PS81_YERPE |
| 19536_chromosome | arsR | *Phytobacter diazotrophicus* | Pd-PT2 | | ELBDOG_05425 | BAC0588\|arsR\|tr\|P74986\|P74986_YEREN | 82.178 | 101 | 17 | 1 | 1 | 100 | 1 | 101 | 6.64e-59 | 172 | 94 | BAC0588\|arsR\|tr\|P74986\|P74986_YEREN |
| 19536_chromosome | baeR | *Phytobacter diazotrophicus* | Pd-PT2 | | ELBDOG_03778 | BAC0039\|baeR\|sp\|P69228\|BAER_ECOLI | 93.333 | 240 | 16 | 0 | 1 | 240 | 1 | 240 | 2,21E-152 | 459 | 100 | BAC0039\|baeR\|sp\|P69228\|BAER_ECOLI |
| 19536_chromosome | bcr | *Phytobacter diazotrophicus* | Pd-PT2 | | ELBDOG_01964 | BAC0041\|bcr\|sp\|P28246\|BCR_ECOLI | 85.859 | 396 | 56 | 0 | 1 | 396 | 1 | 396 | 0 | 661 | 99 | BAC0041\|bcr\|sp\|P28246\|BCR_ECOLI |
| 19536_chromosome | bhsA/ycfR/com | *Phytobacter diazotrophicus* | Pd-PT2 | | ELBDOG_01337 | BAC0049\|bhsA/ycfR/comC\|sp\|P0AB40\|BHSA | 80 | 85 | 17 | 0 | 1 | 85 | 1 | 85 | 3,83E-31 | 140 | 100 | BAC0049\|bhsA/ycfR/comC\|sp\|P0AB40\|BHSA_ |
| 19536_chromosome | chrA | *Phytobacter diazotrophicus* | Pd-PT2 | | ELBDOG_01759 | tr\|A0ABN6LZT4\|A0ABN6LZT4_9ENTR | 100 | 459 | 0 | 0 | 1 | 459 | 1 | 459 | 0 | 901 | 100 | tr\|A0ABN6LZT4\|A0ABN6LZT4_9ENTR |
| 19536_chromosome | chrB | *Phytobacter diazotrophicus* | Pd-PT2 | | ELBDOG_01760 | tr\|A0ABN6LZX9\|A0ABN6LZX9_9ENTR | 100 | 325 | 0 | 0 | 1 | 325 | 1 | 325 | 0 | 665 | 100 | tr\|A0ABN6LZX9\|A0ABN6LZX9_9ENTR |
| 19536_chromosome | copA | *Phytobacter diazotrophicus* | Pd-PT2 | | ELBDOG_04063 | BAC0725\|copA\|sp\|Q59385\|COPA_ECOLI | 84.772 | 834 | 126 | 1 | 1 | 833 | 1 | 834 | 0 | 1390 | 100 | BAC0725\|copA\|sp\|Q59385\|COPA_ECOLI |
| 19536_chromosome | corA | *Phytobacter diazotrophicus* | Pd-PT2 | | ELBDOG_04290 | BAC0641\|corA\|sp\|P0A2R8\|CORA_SALTY | 95.253 | 316 | 15 | 0 | 1 | 316 | 1 | 316 | 0 | 616 | 100 | BAC0641\|corA\|sp\|P0A2R8\|CORA_SALTY |
| 19536_chromosome | corC | *Phytobacter diazotrophicus* | Pd-PT2 | | ELBDOG_04436 | BAC0088\|corC\|sp\|P0A2L3\|CORC_SALTY | 93.493 | 292 | 18 | 1 | 1 | 291 | 1 | 292 | 0 | 526 | 100 | BAC0088\|corC\|sp\|P0A2L3\|CORC_SALTY |
| 19536_chromosome | corD | *Phytobacter diazotrophicus* | Pd-PT2 | | ELBDOG_05225 | BAC0644\|corD\|sp\|Q56017\|APAG_SALTY | 85.6 | 125 | 18 | 0 | 1 | 125 | 1 | 125 | 1,25E-61 | 221 | 100 | BAC0644\|corD\|sp\|Q56017\|APAG_SALTY |
| 19536_chromosome | cpxA | *Phytobacter diazotrophicus* | Pd-PT2 | | ELBDOG_03558 | BAC0532\|cpxA\|tr\|C4WZK5\|C4WZK5_KLEPN | 94.53 | 457 | 25 | 0 | 1 | 457 | 1 | 457 | 0 | 822 | 100 | BAC0532\|cpxA\|tr\|C4WZK5\|C4WZK5_KLEPN |
| 19536_chromosome | cpxR | *Phytobacter diazotrophicus* | Pd-PT2 | | ELBDOG_03557 | BAC0533\|cpxR\|tr\|C4WZK6\|C4WZK6_KLEPN | 96.121 | 232 | 9 | 0 | 1 | 232 | 1 | 232 | 4.62e-155 | 425 | 100 | BAC0533\|cpxR\|tr\|C4WZK6\|C4WZK6_KLEPN |
| 19536_chromosome | cueR/ybbI | *Phytobacter diazotrophicus* | Pd-PT2 | | ELBDOG_04062 | BAC0105\|cueR/ybbI\|sp\|P0A9G4\|CUER_ECO | 84.328 | 134 | 21 | 0 | 1 | 134 | 1 | 134 | 2.51e-86 | 243 | 97 | BAC0105\|cueR/ybbI\|sp\|P0A9G4\|CUER_ECOL |
| 19536_chromosome | cutA | *Phytobacter diazotrophicus* | Pd-PT2 | | ELBDOG_05483 | BAC0113\|cutA\|sp\|P69488\|CUTA_ECOLI | 80.392 | 102 | 20 | 0 | 6 | 107 | 11 | 112 | 8.94e-61 | 177 | 95 | BAC0113\|cutA\|sp\|P69488\|CUTA_ECOLI |
| 19536_chromosome | cutE/lnt | *Phytobacter diazotrophicus* | Pd-PT2 | | ELBDOG_04437 | BAC0115\|cutE/lnt\|sp\|P23930\|LNT_ECOLI | 83.203 | 512 | 86 | 0 | 1 | 512 | 1 | 512 | 0 | 880 | 100 | BAC0115\|cutE/lnt\|sp\|P23930\|LNT_ECOLI |
| 19536_chromosome | dsbA | *Phytobacter diazotrophicus* | Pd-PT2 | | ELBDOG_03955 | BAC0136\|dsbA\|sp\|P0AEG4\|DSBA_ECOLI | 80.769 | 208 | 39 | 1 | 1 | 207 | 1 | 208 | 3,51E-114 | 360 | 100 | BAC0136\|dsbA\|sp\|P0AEG4\|DSBA_ECOLI |
| 19536_chromosome | dsbB | *Phytobacter diazotrophicus* | Pd-PT2 | | ELBDOG_00212 | BAC0137\|dsbB\|sp\|P0A6M2\|DSBB_ECOLI | 82.955 | 176 | 30 | 0 | 1 | 176 | 1 | 176 | 1.18e-112 | 313 | 100 | BAC0137\|dsbB\|sp\|P0A6M2\|DSBB_ECOLI |

| | | | | | | | | | | | | | | | | | | |
|---|---|---|---|---|---|---|---|---|---|---|---|---|---|---|---|---|---|---|
| 19536_chromosome | dsbC | *Phytobacter diazotrophicus* | Pd-PT2 | | ELBDOG_02050 | BAC0138\|dsbC\|sp\|P0AEG6\|DSBC_ECOLI | 82.278 | 237 | 41 | 1 | 1 | 237 | 1 | 236 | 1.87e-149 | 411 | 100 | BAC0138\|dsbC\|sp\|P0AEG6\|DSBC_ECOLI |
| 19536_chromosome | emmdR | *Phytobacter diazotrophicus* | Pd-PT2 | | ELBDOG_05432 | BAC0146\|emmdR\|tr\|D5CJ69\|D5CJ69_ENTC | 89.542 | 459 | 48 | 0 | 1 | 459 | 1 | 459 | 0 | 825 | 99 | BAC0146\|emmdR\|tr\|D5CJ69\|D5CJ69_ENTCC |
| 19536_chromosome | emrA | *Phytobacter diazotrophicus* | Pd-PT2 | | ELBDOG_00497 | BAC0147\|emrA\|sp\|P27303\|EMRA_ECOLI | 83.077 | 390 | 66 | 0 | 1 | 390 | 1 | 390 | 0 | 659 | 100 | BAC0147\|emrA\|sp\|P27303\|EMRA_ECOLI |
| 19536_chromosome | emrB | *Phytobacter diazotrophicus* | Pd-PT2 | | ELBDOG_00498 | BAC0148\|emrB\|sp\|P0AEJ0\|EMRB_ECOLI | 94.024 | 502 | 30 | 0 | 1 | 502 | 1 | 502 | 0 | 939 | 98 | BAC0148\|emrB\|sp\|P0AEJ0\|EMRB_ECOLI |
| 19536_chromosome | emrD | *Phytobacter diazotrophicus* | Pd-PT2 | | ELBDOG_04633 | BAC0149\|emrD\|sp\|P31442\|EMRD_ECOLI | 82.564 | 390 | 68 | 0 | 1 | 390 | 1 | 390 | 0 | 567 | 94 | BAC0149\|emrD\|sp\|P31442\|EMRD_ECOLI |
| 19536_chromosome | emrR | *Phytobacter diazotrophicus* | Pd-PT2 | | ELBDOG_00496 | BAC0559\|emrR\|sp\|P0ACR9\|MPRA_ECOLI | 91.429 | 175 | 15 | 0 | 1 | 175 | 1 | 175 | 1,52E-105 | 335 | 99 | BAC0559\|emrR\|sp\|P0ACR9\|MPRA_ECOLI |
| 19536_chromosome | fabI | *Phytobacter diazotrophicus* | Pd-PT2 | | ELBDOG_00011 | BAC0156\|fabI\|sp\|P0AEK4\|FABI_ECOLI | 93.893 | 262 | 16 | 0 | 1 | 262 | 1 | 262 | 0 | 510 | 100 | BAC0156\|fabI\|sp\|P0AEK4\|FABI_ECOLI |
| 19536_chromosome | fieF/yiip | *Phytobacter diazotrophicus* | Pd-PT2 | | ELBDOG_03555 | BAC0167\|fieF/yiip\|sp\|P69380\|FIEF_ECOLI | 88.356 | 292 | 34 | 0 | 1 | 292 | 1 | 292 | 0 | 516 | 99 | BAC0167\|fieF/yiip\|sp\|P69380\|FIEF_ECOLI |
| 19536_chromosome | glpF | *Phytobacter diazotrophicus* | Pd-PT2 | | ELBDOG_03542 | BAC0181\|glpF\|sp\|P0AER0\|GLPF_ECOLI | 89.362 | 282 | 29 | 1 | 1 | 282 | 1 | 281 | 0 | 515 | 100 | BAC0181\|glpF\|sp\|P0AER0\|GLPF_ECOLI |
| 19536_chromosome | ibpA | *Phytobacter diazotrophicus* | Pd-PT2 | | ELBDOG_04643 | BAC0194\|ibpA\|sp\|P0C054\|IBPA_ECOLI | 94.161 | 137 | 8 | 0 | 1 | 137 | 1 | 137 | 9,34E-80 | 265 | 100 | BAC0194\|ibpA\|sp\|P0C054\|IBPA_ECOLI |
| 19536_chromosome | ibpB | *Phytobacter diazotrophicus* | Pd-PT2 | | ELBDOG_04642 | BAC0195\|ibpB\|sp\|P0C058\|IBPB_ECOLI | 80.986 | 142 | 27 | 0 | 1 | 142 | 1 | 142 | 2,54E-70 | 244 | 100 | BAC0195\|ibpB\|sp\|P0C058\|IBPB_ECOLI |
| 19536_chromosome | iclR | *Phytobacter diazotrophicus* | Pd-PT2 | | ELBDOG_02350 | BAC0196\|iclR\|sp\|P16528\|ICLR_ECOLI | 87.591 | 274 | 34 | 0 | 1 | 274 | 1 | 274 | 0 | 497 | 99 | BAC0196\|iclR\|sp\|P16528\|ICLR_ECOLI |
| 19536_chromosome | kexD | *Phytobacter diazotrophicus* | Pd-PT2 | | ELBDOG_04267 | BAC0492\|kexD\|tr\|A6TA71\|A6TA71_KLEP7 | 86.017 | 1037 | 145 | 0 | 1 | 1037 | 1 | 1037 | 0 | 1835 | 99 | BAC0492\|kexD\|tr\|A6TA71\|A6TA71_KLEP7 |
| 19536_chromosome | kpnE | *Phytobacter diazotrophicus* | Pd-PT2 | | ELBDOG_01499 | BAC0476\|kpnE\|tr\|C4X7Z3\|C4X7Z3_KLEPN | 81.667 | 120 | 22 | 0 | 1 | 120 | 1 | 120 | 1.63e-65 | 189 | 100 | BAC0476\|kpnE\|tr\|C4X7Z3\|C4X7Z3_KLEPN |
| 19536_chromosome | kpnF | *Phytobacter diazotrophicus* | Pd-PT2 | | ELBDOG_01498 | BAC0477\|kpnF\|tr\|C4X7Z4\|C4X7Z4_KLEPN | 83.486 | 109 | 18 | 0 | 1 | 109 | 1 | 109 | 6.4e-63 | 182 | 100 | BAC0477\|kpnF\|tr\|C4X7Z4\|C4X7Z4_KLEPN |
| 19536_chromosome | kpnO | *Phytobacter diazotrophicus* | Pd-PT2 | | ELBDOG_01982 | BAC0529\|kpnO\|tr\|C4XBC3\|C4XBC3_KLEPN | 82.667 | 375 | 53 | 3 | 1 | 373 | 1 | 365 | 0 | 607 | 100 | BAC0529\|kpnO\|tr\|C4XBC3\|C4XBC3_KLEPN |
| 19536_chromosome | marA | *Phytobacter diazotrophicus* | Pd-PT2 | | ELBDOG_00367 | BAC0560\|marA\|sp\|P0ACH5\|MARA_ECOLI | 92.126 | 127 | 10 | 0 | 1 | 127 | 1 | 127 | 2,63E-71 | 245 | 100 | BAC0560\|marA\|sp\|P0ACH5\|MARA_ECOLI |
| 19536_chromosome | marR | *Phytobacter diazotrophicus* | Pd-PT2 | | ELBDOG_00366 | BAC0561\|marR\|sp\|P27245\|MARR_ECOLI | 87.5 | 144 | 18 | 0 | 11 | 154 | 1 | 144 | 5,68E-79 | 266 | 94 | BAC0561\|marR\|sp\|P27245\|MARR_ECOLI |
| 19536_chromosome | mdfA/cmr | *Phytobacter diazotrophicus* | Pd-PT2 | | ELBDOG_00721 | BAC0208\|mdfA/cmr\|sp\|P0AEY8\|MDFA_ECO | 87.286 | 409 | 52 | 0 | 1 | 409 | 1 | 409 | 0 | 716 | 99 | BAC0208\|mdfA/cmr\|sp\|P0AEY8\|MDFA_ECOL |
| 19536_chromosome | mdtB/yegN | *Phytobacter diazotrophicus* | Pd-PT2 | | ELBDOG_03782 | BAC0211\|mdtB/yegN\|sp\|P76398\|MDTB_ECO | 90.288 | 1040 | 101 | 0 | 1 | 1040 | 1 | 1040 | 0 | 1839 | 100 | BAC0211\|mdtB/yegN\|sp\|P76398\|MDTB_ECO |
| 19536_chromosome | mdtC/yegO | *Phytobacter diazotrophicus* | Pd-PT2 | | ELBDOG_03781 | BAC0212\|mdtC/yegO\|sp\|P76399\|MDTC_EC | 89.756 | 1025 | 105 | 0 | 1 | 1025 | 1 | 1025 | 0 | 1823 | 100 | BAC0212\|mdtC/yegO\|sp\|P76399\|MDTC_ECO |
| 19536_chromosome | mdtG/yceE | *Phytobacter diazotrophicus* | Pd-PT2 | | ELBDOG_01276 | BAC0215\|mdtG/yceE\|sp\|P25744\|MDTG_EC | 83.168 | 404 | 68 | 0 | 2 | 405 | 5 | 408 | 0 | 660 | 99 | BAC0215\|mdtG/yceE\|sp\|P25744\|MDTG_ECO |
| 19536_chromosome | mdtK/ydhE | *Phytobacter diazotrophicus* | Pd-PT2 | | ELBDOG_04167 | BAC0218\|mdtK/ydhE\|sp\|P37340\|MDTK_ECO | 89.059 | 457 | 50 | 0 | 1 | 457 | 1 | 457 | 0 | 813 | 100 | BAC0218\|mdtK/ydhE\|sp\|P37340\|MDTK_ECO |
| 19536_chromosome | mgtA | *Phytobacter diazotrophicus* | Pd-PT2 | | ELBDOG_04716 | BAC0087\|mgtA\|sp\|P0ABB8\|ATMA_ECOLI | 85.128 | 901 | 131 | 1 | 1 | 901 | 1 | 898 | 0 | 1600 | 100 | BAC0087\|mgtA\|sp\|P0ABB8\|ATMA_ECOLI |
| 19536_chromosome | mntH/yfeP | *Phytobacter diazotrophicus* | Pd-PT2 | | ELBDOG_03922 | BAC0251\|mntH/yfeP\|sp\|P0A769\|MNTH_ECO | 90.291 | 412 | 40 | 0 | 1 | 412 | 1 | 412 | 0 | 731 | 100 | BAC0251\|mntH/yfeP\|sp\|P0A769\|MNTH_ECO |
| 19536_chromosome | mntP/yebN | *Phytobacter diazotrophicus* | Pd-PT2 | | ELBDOG_04841 | BAC0252\|mntP/yebN\|sp\|P76264\|MNTP_EC | 82.258 | 186 | 33 | 0 | 1 | 186 | 1 | 186 | 8.51e-113 | 315 | 99 | BAC0252\|mntP/yebN\|sp\|P76264\|MNTP_ECO |
| 19536_chromosome | mntR | *Phytobacter diazotrophicus* | Pd-PT2 | | ELBDOG_05146 | BAC0253\|mntR\|sp\|P0A9F1\|MNTR_ECOLI | 89.542 | 153 | 15 | 1 | 1 | 152 | 1 | 153 | 6,73E-81 | 269 | 97 | BAC0253\|mntR\|sp\|P0A9F1\|MNTR_ECOLI |
| 19536_chromosome | modA | *Phytobacter diazotrophicus* | Pd-PT2 | | ELBDOG_05088 | BAC0609\|modA\|sp\|P37329\|MODA_ECOLI | 83.529 | 255 | 42 | 0 | 1 | 255 | 1 | 255 | 2,40E-144 | 441 | 99 | BAC0609\|modA\|sp\|P37329\|MODA_ECOLI |
| 19536_chromosome | modB | *Phytobacter diazotrophicus* | Pd-PT2 | | ELBDOG_05089 | BAC0610\|modB\|sp\|P0AF01\|MODB_ECOLI | 91.703 | 229 | 19 | 0 | 1 | 229 | 1 | 229 | 1.23e-140 | 388 | 100 | BAC0610\|modB\|sp\|P0AF01\|MODB_ECOLI |
| 19536_chromosome | modC | *Phytobacter diazotrophicus* | Pd-PT2 | | ELBDOG_05090 | BAC0611\|modC\|sp\|P09833\|MODC_ECOLI | 85.795 | 352 | 50 | 0 | 1 | 352 | 1 | 352 | 0 | 582 | 100 | BAC0611\|modC\|sp\|P09833\|MODC_ECOLI |
| 19536_chromosome | modE | *Phytobacter diazotrophicus* | Pd-PT2 | | ELBDOG_05085 | BAC0608\|modE\|sp\|P0A9G8\|MODE_ECOLI | 82.443 | 262 | 46 | 0 | 1 | 262 | 1 | 262 | 6.65e-142 | 394 | 100 | BAC0608\|modE\|sp\|P0A9G8\|MODE_ECOLI |
| 19536_chromosome | ncrA | *Phytobacter diazotrophicus* | Pd-PT2 | | ELBDOG_01764 | BAC0263\|ncrA\|tr\|Q06VT3\|Q06VT3_9BACT | 100 | 432 | 0 | 0 | 1 | 432 | 1 | 432 | 0 | 865 | 100 | BAC0263\|ncrA\|tr\|Q06VT3\|Q06VT3_9BACT |
| 19536_chromosome | ncrB | *Phytobacter diazotrophicus* | Pd-PT2 | | ELBDOG_01765 | BAC0264\|ncrB\|tr\|Q06VT2\|Q06VT2_9BACT | 100 | 89 | 0 | 0 | 1 | 89 | 1 | 89 | 1.15e-61 | 177 | 100 | BAC0264\|ncrB\|tr\|Q06VT2\|Q06VT2_9BACT |
| 19536_chromosome | ncrC | *Phytobacter diazotrophicus* | Pd-PT2 | | ELBDOG_01766 | BAC0265\|ncrC\|tr\|D5CKG5\|D5CKG5_ENTCC | 100 | 376 | 0 | 0 | 1 | 376 | 1 | 376 | 0 | 768 | 100 | BAC0265\|ncrC\|tr\|D5CKG5\|D5CKG5_ENTCC |
| 19536_chromosome | ncrY | *Phytobacter diazotrophicus* | Pd-PT2 | | ELBDOG_01767 | BAC0266\|ncrY\|tr\|Q06VT0\|Q06VT0_9BACT | 100 | 136 | 0 | 0 | 1 | 136 | 5 | 140 | 1,67E-85 | 282 | 100 | BAC0266\|ncrY\|tr\|Q06VT0\|Q06VT0_9BACT |
| 19536_chromosome | nfsA | *Phytobacter diazotrophicus* | Pd-PT2 | | ELBDOG_00736 | BAC0540\|nfsA\|sp\|P17117\|NFSA_ECOLI | 81.667 | 240 | 44 | 0 | 1 | 240 | 1 | 240 | 5,54E-129 | 397 | 100 | BAC0540\|nfsA\|sp\|P17117\|NFSA_ECOLI |
| 19536_chromosome | nikA | *Phytobacter diazotrophicus* | Pd-PT2 | | ELBDOG_00795 | BAC0270\|nikA\|sp\|P33590\|NIKA_ECOLI | 80.88 | 523 | 100 | 0 | 1 | 523 | 2 | 524 | 0 | 899 | 100 | BAC0270\|nikA\|sp\|P33590\|NIKA_ECOLI |
| 19536_chromosome | nikB | *Phytobacter diazotrophicus* | Pd-PT2 | | ELBDOG_00794 | BAC0271\|nikB\|sp\|P33591\|NIKB_ECOLI | 84.395 | 314 | 49 | 0 | 1 | 314 | 1 | 314 | 0 | 549 | 100 | BAC0271\|nikB\|sp\|P33591\|NIKB_ECOLI |
| 19536_chromosome | nikC | *Phytobacter diazotrophicus* | Pd-PT2 | | ELBDOG_00793 | BAC0272\|nikC\|sp\|P0AFA9\|NIKC_ECOLI | 84.477 | 277 | 43 | 0 | 1 | 277 | 1 | 277 | 5.59e-163 | 449 | 100 | BAC0272\|nikC\|sp\|P0AFA9\|NIKC_ECOLI |
| 19536_chromosome | nikR | *Phytobacter diazotrophicus* | Pd-PT2 | | ELBDOG_00790 | BAC0275\|nikR\|sp\|P0A6Z6\|NIKR_ECOLI | 82.576 | 132 | 23 | 0 | 1 | 132 | 1 | 132 | 1.74e-68 | 199 | 89 | BAC0275\|nikR\|sp\|P0A6Z6\|NIKR_ECOLI |
| 19536_chromosome | oqxA | *Phytobacter diazotrophicus* | Pd-PT2 | | ELBDOG_03180 | BAC0294\|oqxA\|tr\|Q69HW3\|Q69HW3_ECOL | 90.537 | 391 | 37 | 0 | 1 | 391 | 1 | 391 | 0 | 683 | 100 | BAC0294\|oqxA\|tr\|Q69HW3\|Q69HW3_ECOLX |
| 19536_chromosome | oqxB | *Phytobacter diazotrophicus* | Pd-PT2 | | ELBDOG_03181 | BAC0295\|oqxB\|tr\|Q69HW2\|Q69HW2_ECOL | 96.952 | 1050 | 32 | 0 | 1 | 1050 | 1 | 1050 | 0 | 2056 | 100 | BAC0295\|oqxB\|tr\|Q69HW2\|Q69HW2_ECOLX |
| 19536_chromosome | ostA/lptD | *Phytobacter diazotrophicus* | Pd-PT2 | | ELBDOG_05229 | BAC0296\|ostA/lptD\|sp\|P31554\|LPTD_ECOL | 81.783 | 785 | 138 | 4 | 9 | 789 | 1 | 784 | 0 | 1358 | 99 | BAC0296\|ostA/lptD\|sp\|P31554\|LPTD_ECOLI |
| 19536_chromosome | oxyRkp | *Phytobacter diazotrophicus* | Pd-PT2 | | ELBDOG_03503 | BAC0536\|oxyRkp\|tr\|C4WZN6\|C4WZN6_KLE | 97.705 | 305 | 7 | 0 | 1 | 305 | 1 | 305 | 0 | 611 | 100 | BAC0536\|oxyRkp\|tr\|C4WZN6\|C4WZN6_KLEP |
| 19536_chromosome | pcoA | *Phytobacter diazotrophicus* | Pd-PT2 | | ELBDOG_00614 | BAC0303\|pcoA\|sp\|Q47452\|PCOA_ECOLX | 100 | 605 | 0 | 0 | 1 | 605 | 1 | 605 | 0 | 1255 | 100 | BAC0303\|pcoA\|sp\|Q47452\|PCOA_ECOLX |
| 19536_chromosome | pcoB | *Phytobacter diazotrophicus* | Pd-PT2 | | ELBDOG_00613 | BAC0304\|pcoB\|sp\|Q47453\|PCOB_ECOLX | 99.662 | 296 | 1 | 0 | 3 | 298 | 1 | 296 | 0 | 605 | 99 | BAC0304\|pcoB\|sp\|Q47453\|PCOB_ECOLX |
| 19536_chromosome | pcoC | *Phytobacter diazotrophicus* | Pd-PT2 | | ELBDOG_00612 | BAC0305\|pcoC\|sp\|Q47454\|PCOC_ECOLX | 100 | 126 | 0 | 0 | 1 | 126 | 1 | 126 | 1,04E-75 | 256 | 100 | BAC0305\|pcoC\|sp\|Q47454\|PCOC_ECOLX |
| 19536_chromosome | pcoD | *Phytobacter diazotrophicus* | Pd-PT2 | | ELBDOG_00611 | BAC0306\|pcoD\|sp\|Q47455\|PCOD_ECOLX | 100 | 309 | 0 | 0 | 1 | 309 | 1 | 309 | 0 | 612 | 100 | BAC0306\|pcoD\|sp\|Q47455\|PCOD_ECOLX |
| 19536_chromosome | pcoE | *Phytobacter diazotrophicus* | Pd-PT2 | | ELBDOG_00608 | BAC0307\|pcoE\|sp\|Q47459\|PCOE_ECOLX | 90.972 | 144 | 13 | 0 | 1 | 144 | 1 | 144 | 1.94e-83 | 237 | 100 | BAC0307\|pcoE\|sp\|Q47459\|PCOE_ECOLX |
| 19536_chromosome | pcoR | *Phytobacter diazotrophicus* | Pd-PT2 | | ELBDOG_00610 | BAC0308\|pcoR\|sp\|Q47456\|PCOR_ECOLX | 100 | 226 | 0 | 0 | 1 | 226 | 1 | 226 | 6,75E-153 | 457 | 100 | BAC0308\|pcoR\|sp\|Q47456\|PCOR_ECOLX |
| 19536_chromosome | pcoS | *Phytobacter diazotrophicus* | Pd-PT2 | | ELBDOG_00609 | BAC0309\|pcoS\|sp\|Q47457\|PCOS_ECOLX | 98.712 | 466 | 6 | 0 | 1 | 466 | 1 | 466 | 0 | 945 | 100 | BAC0309\|pcoS\|sp\|Q47457\|PCOS_ECOLX |
| 19536_chromosome | phoB | *Phytobacter diazotrophicus* | Pd-PT2 | | ELBDOG_01355 | BAC0530\|phoB\|tr\|C4X6T6\|C4X6T6_KLEPN | 90.991 | 222 | 20 | 0 | 1 | 222 | 15 | 236 | 3,26E-136 | 417 | 99 | BAC0530\|phoB\|tr\|C4X6T6\|C4X6T6_KLEPN |
| 19536_chromosome | phoR | *Phytobacter diazotrophicus* | Pd-PT2 | | ELBDOG_01354 | BAC0531\|phoR\|tr\|C4X6T5\|C4X6T5_KLEPN | 81.59 | 478 | 87 | 1 | 1 | 477 | 5 | 482 | 0 | 827 | 99 | BAC0531\|phoR\|tr\|C4X6T5\|C4X6T5_KLEPN |
| 19536_chromosome | pitA | *Phytobacter diazotrophicus* | Pd-PT2 | | ELBDOG_01600 | BAC0312\|pitA\|sp\|P0AFJ7\|PITA_ECOLI | 85.972 | 499 | 69 | 1 | 1 | 498 | 1 | 499 | 0 | 846 | 100 | BAC0312\|pitA\|sp\|P0AFJ7\|PITA_ECOLI |
| 19536_chromosome | pstA | *Phytobacter diazotrophicus* | Pd-PT2 | | ELBDOG_04673 | BAC0315\|pstA\|sp\|P07654\|PSTA_ECOLI | 91.525 | 295 | 25 | 0 | 1 | 295 | 1 | 295 | 0 | 544 | 100 | BAC0315\|pstA\|sp\|P07654\|PSTA_ECOLI |
| 19536_chromosome | pstB | *Phytobacter diazotrophicus* | Pd-PT2 | | ELBDOG_04672 | BAC0316\|pstB\|sp\|P0AAH0\|PSTB_ECOLI | 97.276 | 257 | 7 | 0 | 1 | 257 | 1 | 257 | 0 | 526 | 100 | BAC0316\|pstB\|sp\|P0AAH0\|PSTB_ECOLI |
| 19536_chromosome | pstC | *Phytobacter diazotrophicus* | Pd-PT2 | | ELBDOG_04674 | BAC0317\|pstC\|sp\|P0AGH8\|PSTC_ECOLI | 94.984 | 319 | 16 | 0 | 1 | 319 | 1 | 319 | 0 | 594 | 100 | BAC0317\|pstC\|sp\|P0AGH8\|PSTC_ECOLI |
| 19536_chromosome | pstS | *Phytobacter diazotrophicus* | Pd-PT2 | | ELBDOG_04675 | BAC0318\|pstS\|sp\|P0AG82\|PSTS_ECOLI | 87.861 | 346 | 42 | 0 | 1 | 346 | 1 | 346 | 0 | 602 | 100 | BAC0318\|pstS\|sp\|P0AG82\|PSTS_ECOLI |
| 19536_chromosome | rcnR/yohL | *Phytobacter diazotrophicus* | Pd-PT2 | | ELBDOG_03363 | BAC0332\|rcnR/yohL\|sp\|P64530\|RCNR_ECO | 87.778 | 90 | 11 | 0 | 1 | 90 | 1 | 90 | 2,23E-39 | 161 | 100 | BAC0332\|rcnR/yohL\|sp\|P64530\|RCNR_ECOL |
| 19536_chromosome | robA | *Phytobacter diazotrophicus* | Pd-PT2 | | ELBDOG_01164 | BAC0334\|robA\|sp\|P0ACI0\|ROB_ECOLI | 81.661 | 289 | 53 | 0 | 1 | 289 | 1 | 289 | 0 | 496 | 100 | BAC0334\|robA\|sp\|P0ACI0\|ROB_ECOLI |
| 19536_chromosome | rpoS | *Phytobacter diazotrophicus* | Pd-PT2 | | ELBDOG_02671 | BAC0335\|rpoS\|sp\|P35540\|RPOS_SHIFL | 98.788 | 330 | 4 | 0 | 1 | 330 | 1 | 330 | 0 | 652 | 100 | BAC0335\|rpoS\|sp\|P35540\|RPOS_SHIFL |
| 19536_chromosome | silA | *Phytobacter diazotrophicus* | Pd-PT2 | | ELBDOG_00621 | BAC0341\|silA\|sp\|Q9ZHC9\|SILA_SALTM | 99.237 | 1048 | 8 | 0 | 1 | 1048 | 1 | 1048 | 0 | 2106 | 100 | BAC0341\|silA\|sp\|Q9ZHC9\|SILA_SALTM |
| 19536_chromosome | silB | *Phytobacter diazotrophicus* | Pd-PT2 | | ELBDOG_00622 | BAC0342\|silB\|sp\|Q9ZHD0\|SILB_SALTM | 96.977 | 430 | 13 | 0 | 1 | 430 | 1 | 430 | 0 | 862 | 100 | BAC0342\|silB\|sp\|Q9ZHD0\|SILB_SALTM |
| 19536_chromosome | silC | *Phytobacter diazotrophicus* | Pd-PT2 | | ELBDOG_00624 | BAC0343\|silC\|sp\|Q9ZHD2\|SILC_SALTM | 99.349 | 461 | 3 | 0 | 1 | 461 | 1 | 461 | 0 | 931 | 100 | BAC0343\|silC\|sp\|Q9ZHD2\|SILC_SALTM |
| 19536_chromosome | silE | *Phytobacter diazotrophicus* | Pd-PT2 | | ELBDOG_00627 | BAC0344\|silE\|sp\|Q9Z4N3\|SILE_SALTM | 92.308 | 143 | 11 | 0 | 1 | 143 | 1 | 143 | 6,07E-81 | 268 | 100 | BAC0344\|silE\|sp\|Q9Z4N3\|SILE_SALTM |
| 19536_chromosome | silF | *Phytobacter diazotrophicus* | Pd-PT2 | | ELBDOG_00623 | tr\|R4WBT7\|R4WBT7_KLEPN | 99.145 | 117 | 1 | 0 | 1 | 117 | 1 | 117 | 1.41e-84 | 237 | 100 | tr\|R4WBT7\|R4WBT7_KLEPN |
| 19536_chromosome | silP | *Phytobacter diazotrophicus* | Pd-PT2 | | ELBDOG_00619 | BAC0346\|silP\|sp\|Q9ZHC7\|SILP_SALTM | 96.324 | 816 | 27 | 2 | 1 | 815 | 11 | 824 | 0 | 1590 | 100 | BAC0346\|silP\|sp\|Q9ZHC7\|SILP_SALTM |
| 19536_chromosome | silR | *Phytobacter diazotrophicus* | Pd-PT2 | | ELBDOG_00625 | BAC0347\|silR\|sp\|Q9ZHD3\|SILR_SALTM | 95.175 | 228 | 9 | 2 | 1 | 226 | 1 | 228 | 1,20E-138 | 424 | 100 | BAC0347\|silR\|sp\|Q9ZHD3\|SILR_SALTM |
| 19536_chromosome | silS | *Phytobacter diazotrophicus* | Pd-PT2 | | ELBDOG_00626 | BAC0348\|silS\|sp\|Q9ZHD4\|SILS_SALTM | 93.737 | 495 | 27 | 3 | 1 | 491 | 1 | 495 | 0 | 932 | 100 | BAC0348\|silS\|sp\|Q9ZHD4\|SILS_SALTM |
| 19536_chromosome | smdA | *Phytobacter diazotrophicus* | Pd-PT2 | | ELBDOG_04116 | BAC0353\|smdA\|tr\|A7VN01\|A7VN01_SERMA | 81.261 | 587 | 110 | 0 | 1 | 587 | 1 | 587 | 0 | 951 | 100 | BAC0353\|smdA\|tr\|A7VN01\|A7VN01_SERMA |
| 19536_chromosome | sodA | *Phytobacter diazotrophicus* | Pd-PT2 | | ELBDOG_03562 | BAC0368\|sodA\|sp\|P00448\|SODM_ECOLI | 97.087 | 206 | 6 | 0 | 1 | 206 | 1 | 206 | 1,32E-136 | 417 | 100 | BAC0368\|sodA\|sp\|P00448\|SODM_ECOLI |
| 19536_chromosome | sodB | *Phytobacter diazotrophicus* | Pd-PT2 | | ELBDOG_04178 | BAC0707\|sodB\|sp\|P0AGD3\|SODF_ECOLI | 90.674 | 193 | 18 | 0 | 1 | 193 | 1 | 193 | 2,05E-117 | 367 | 100 | BAC0707\|sodB\|sp\|P0AGD3\|SODF_ECOLI |
| 19536_chromosome | soxR | *Phytobacter diazotrophicus* | Pd-PT2 | | ELBDOG_03431 | BAC0370\|soxR\|sp\|P0ACS2\|SOXR_ECOLI | 88.816 | 152 | 17 | 0 | 1 | 152 | 1 | 152 | 7,89E-86 | 281 | 100 | BAC0370\|soxR\|sp\|P0ACS2\|SOXR_ECOLI |
| 19536_chromosome | soxS | *Phytobacter diazotrophicus* | Pd-PT2 | | ELBDOG_03432 | BAC0371\|soxS\|sp\|P0A9E2\|SOXS_ECOLI | 90.476 | 105 | 10 | 0 | 1 | 105 | 1 | 105 | 3.8e-69 | 197 | 98 | BAC0371\|soxS\|sp\|P0A9E2\|SOXS_ECOLI |
| 19536_chromosome | sugE | *Phytobacter diazotrophicus* | Pd-PT2 | | ELBDOG_05448 | BAC0378\|sugE\|sp\|P69937\|SUGE_ECOLI | 87.5 | 104 | 13 | 0 | 1 | 104 | 1 | 104 | 3.32e-59 | 172 | 99 | BAC0378\|sugE\|sp\|P69937\|SUGE_ECOLI |
| 19536_chromosome | tolC | *Phytobacter diazotrophicus* | Pd-PT2 | | ELBDOG_02768 | BAC0393\|tolC\|sp\|P02930\|TOLC_ECOLI | 86.57 | 484 | 61 | 2 | 1 | 480 | 1 | 484 | 0 | 823 | 99 | BAC0393\|tolC\|sp\|P02930\|TOLC_ECOLI |
| 19536_chromosome | ychH | *Phytobacter diazotrophicus* | Pd-PT2 | | ELBDOG_05703 | BAC0434\|ychH\|sp\|P0AB49\|YCHH_ECOLI | 86.957 | 92 | 11 | 1 | 1 | 91 | 1 | 92 | 1,89E-30 | 139 | 100 | BAC0434\|ychH\|sp\|P0AB49\|YCHH_ECOLI |
| 19536_chromosome | yieF | *Phytobacter diazotrophicus* | Pd-PT2 | | ELBDOG_04665 | BAC0541\|yieF\|sp\|P0AGE6\|YIEF_ECOLI | 86.631 | 187 | 25 | 0 | 1 | 187 | 1 | 187 | 2.62e-122 | 338 | 99 | BAC0541\|yieF\|sp\|P0AGE6\|YIEF_ECOLI |
| 19536_chromosome | zntR/yhdM | *Phytobacter diazotrophicus* | Pd-PT2 | | ELBDOG_05615 | BAC0462\|zntR/yhdM\|sp\|P0ACS5\|ZNTR_EC | 86.861 | 137 | 18 | 0 | 1 | 137 | 1 | 137 | 9.85e-90 | 252 | 99 | BAC0462\|zntR/yhdM\|sp\|P0ACS5\|ZNTR_ECO |
| 19536_chromosome | znuB/yebI | *Phytobacter diazotrophicus* | Pd-PT2 | | ELBDOG_00687 | BAC0464\|znuB/yebI\|sp\|P39832\|ZNUB_ECO | 93.487 | 261 | 17 | 0 | 1 | 261 | 1 | 261 | 2,13E-159 | 479 | 100 | BAC0464\|znuB/yebI\|sp\|P39832\|ZNUB_ECOL |
| 19536_chromosome | znuC/yebM | *Phytobacter diazotrophicus* | Pd-PT2 | | ELBDOG_00686 | BAC0465\|znuC/yebM\|sp\|P0A9X1\|ZNUC_EC | 88.4 | 250 | 29 | 0 | 1 | 250 | 1 | 250 | 5,21E-150 | 452 | 99 | BAC0465\|znuC/yebM\|sp\|P0A9X1\|ZNUC_ECO |
| 19536_chromosome | zraR/hydH | *Phytobacter diazotrophicus* | Pd-PT2 | | ELBDOG_00159 | BAC0467\|zraR/hydH\|sp\|P14375\|ZRAR_ECO | 83.521 | 443 | 71 | 1 | 1 | 443 | 1 | 441 | 0 | 746 | 100 | BAC0467\|zraR/hydH\|sp\|P14375\|ZRAR_ECOL |
| 19536_chromosome | zraR/hydH | *Phytobacter diazotrophicus* | Pd-PT2 | | ELBDOG_03613 | BAC0467\|zraR/hydH\|sp\|P14375\|ZRAR_ECO | 87.5 | 8 | 1 | 0 | 6 | 13 | 320 | 327 | 6 | 18.1 | 93 | BAC0467\|zraR/hydH\|sp\|P14375\|ZRAR_ECOL |
| 19536_chromosome | zupT/ygiE | *Phytobacter diazotrophicus* | Pd-PT2 | | ELBDOG_02764 | BAC0469\|zupT/ygiE\|sp\|P0A8H3\|ZUPT_ECO | 88.803 | 259 | 27 | 1 | 1 | 259 | 1 | 257 | 9,00E-142 | 431 | 100 | BAC0469\|zupT/ygiE\|sp\|P0A8H3\|ZUPT_ECOL |
| 19536_chromosome | zur/yjbK | *Phytobacter diazotrophicus* | Pd-PT2 | | ELBDOG_03451 | BAC0470\|zur/yjbK\|sp\|P0AC51\|ZUR_ECOLI | 88.304 | 171 | 20 | 0 | 1 | 171 | 1 | 171 | 2.17e-114 | 317 | 100 | BAC0470\|zur/yjbK\|sp\|P0AC51\|ZUR_ECOLI |
| 20006_plasmid_0 | merA | *Phytobacter diazotrophicus* | Pd-PT1 | 1 | OPEDAB_0049 | sp\|P94702\|MERA_ENTAG | 99.465 | 561 | 3 | 0 | 1 | 561 | 1 | 561 | 0 | 1131 | 100 | sp\|P94702\|MERA_ENTAG |
| 20006_plasmid_0 | merC | *Phytobacter diazotrophicus* | Pd-PT1 | 1 | OPEDAB_0050 | BAC0664\|merC\|tr\|O66048\|O66048_PSEST | 80.142 | 141 | 28 | 0 | 1 | 141 | 1 | 141 | 2,01E-63 | 226 | 100 | BAC0664\|merC\|tr\|O66048\|O66048_PSEST |
| 20006_plasmid_0 | merD | *Phytobacter diazotrophicus* | Pd-PT1 | 1 | OPEDAB_0048 | sp\|P0A2Q7\|MERD_ENTAG | 100 | 121 | 0 | 0 | 1 | 121 | 1 | 121 | 1.72e-83 | 235 | 100 | sp\|P0A2Q7\|MERD_ENTAG |
| 20006_plasmid_0 | merE | *Phytobacter diazotrophicus* | Pd-PT1 | 1 | OPEDAB_0047 | BAC0672\|merE\|tr\|Q79BE4\|Q79BE4_PSEST | 96.154 | 78 | 3 | 0 | 1 | 78 | 1 | 78 | 2,00E-51 | 150 | 100 | BAC0672\|merE\|tr\|Q79BE4\|Q79BE4_PSEST |
| 20006_plasmid_0 | merP | *Phytobacter diazotrophicus* | Pd-PT1 | 1 | OPEDAB_0051 | sp\|P0A218\|MERP_ENTCL | 100 | 91 | 0 | 0 | 1 | 91 | 1 | 91 | 9,90E-49 | 182 | 100 | sp\|P0A218\|MERP_ENTCL |
| 20006_plasmid_0 | merR | *Phytobacter diazotrophicus* | Pd-PT1 | 1 | OPEDAB_0053 | BAC0689\|merR\|tr\|Q934S8\|Q934S8_THIFE | 88.742 | 151 | 17 | 0 | 1 | 151 | 1 | 151 | 1.76e-98 | 275 | 100 | BAC0689\|merR\|tr\|Q934S8\|Q934S8_THIFE |

| | | | | | | | | | | | | | | | | | | |
|---|---|---|---|---|---|---|---|---|---|---|---|---|---|---|---|---|---|---|
| 20006_plasmid_0 | merT | *Phytobacter diazotrophicus* | Pd-PT1 | 1 | OPEDAB_0052 | sp\|P94700\|MERT_ENTAG | 100 | 120 | 0 | 0 | 2 | 121 | 7 | 126 | 2.75e-84 | 237 | 99 | sp\|P94700\|MERT_ENTAG |
| 20006_chromosome | acrA | *Phytobacter diazotrophicus* | Pd-PT1 | | EFJFPP_02913 | BAC0005\|acrA\|sp\|P0AE06\|ACRA_ECOLI | 84.171 | 398 | 62 | 1 | 1 | 398 | 1 | 397 | 0 | 642 | 100 | BAC0005\|acrA\|sp\|P0AE06\|ACRA_ECOLI |
| 20006_chromosome | acrB | *Phytobacter diazotrophicus* | Pd-PT1 | | EFJFPP_02912 | BAC0006\|acrB\|sp\|P31224\|ACRB_ECOLI | 89.228 | 1049 | 113 | 0 | 1 | 1049 | 1 | 1049 | 0 | 1907 | 100 | BAC0006\|acrB\|sp\|P31224\|ACRB_ECOLI |
| 20006_chromosome | acrD | *Phytobacter diazotrophicus* | Pd-PT1 | | EFJFPP_03110 | BAC0563\|acrD\|tr\|Q8ZN77\|Q8ZN77_SALTY | 90.725 | 1035 | 96 | 0 | 1 | 1035 | 1 | 1035 | 0 | 1945 | 99 | BAC0563\|acrD\|tr\|Q8ZN77\|Q8ZN77_SALTY |
| 20006_chromosome | actP/yjcG | *Phytobacter diazotrophicus* | Pd-PT1 | | EFJFPP_04031 | BAC0564\|actP/yjcG\|sp\|P32705\|ACTP_ECOL | 90.71 | 549 | 51 | 0 | 1 | 549 | 1 | 549 | 0 | 1009 | 100 | BAC0564\|actP/yjcG\|sp\|P32705\|ACTP_ECOLI |
| 20006_chromosome | arsB | *Phytobacter diazotrophicus* | Pd-PT1 | | EFJFPP_05363 | BAC0577\|arsB\|sp\|P74985\|ARSB_YEREN | 90.443 | 429 | 41 | 0 | 1 | 429 | 1 | 429 | 0 | 769 | 100 | BAC0577\|arsB\|sp\|P74985\|ARSB_YEREN |
| 20006_chromosome | arsC | *Phytobacter diazotrophicus* | Pd-PT1 | | EFJFPP_01459 | BAC0584\|arsC\|sp\|O50595\|ARSC_ACIMA | 92.199 | 141 | 11 | 0 | 1 | 141 | 1 | 141 | 3,26E-80 | 269 | 100 | BAC0584\|arsC\|sp\|O50595\|ARSC_ACIMA |
| 20006_chromosome | arsC | *Phytobacter diazotrophicus* | Pd-PT1 | | EFJFPP_05364 | BAC0584\|arsC\|sp\|O50595\|ARSC_ACIMA | 83.688 | 141 | 23 | 0 | 1 | 141 | 1 | 141 | 3,01E-75 | 256 | 100 | BAC0584\|arsC\|sp\|O50595\|ARSC_ACIMA |
| 20006_chromosome | arsH | *Phytobacter diazotrophicus* | Pd-PT1 | | EFJFPP_05361 | BAC0034\|arsH\|tr\|E8PS81\|E8PS81_YERPE | 92.241 | 232 | 18 | 0 | 1 | 232 | 1 | 232 | 7,10E-150 | 450 | 100 | BAC0034\|arsH\|tr\|E8PS81\|E8PS81_YERPE |
| 20006_chromosome | arsR | *Phytobacter diazotrophicus* | Pd-PT1 | | EFJFPP_05362 | BAC0588\|arsR\|tr\|P74986\|P74986_YEREN | 82.178 | 101 | 17 | 1 | 1 | 100 | 1 | 101 | 9.43e-59 | 172 | 94 | BAC0588\|arsR\|tr\|P74986\|P74986_YEREN |
| 20006_chromosome | baeR | *Phytobacter diazotrophicus* | Pd-PT1 | | EFJFPP_01652 | BAC0039\|baeR\|sp\|P69228\|BAER_ECOLI | 93.75 | 240 | 15 | 0 | 1 | 240 | 1 | 240 | 7,63E-154 | 461 | 100 | BAC0039\|baeR\|sp\|P69228\|BAER_ECOLI |
| 20006_chromosome | bcr | *Phytobacter diazotrophicus* | Pd-PT1 | | EFJFPP_04609 | BAC0041\|bcr\|sp\|P28246\|BCR_ECOLI | 85.859 | 396 | 56 | 0 | 1 | 396 | 1 | 396 | 0 | 662 | 99 | BAC0041\|bcr\|sp\|P28246\|BCR_ECOLI |
| 20006_chromosome | bhsA/ycfR/com | *Phytobacter diazotrophicus* | Pd-PT1 | | EFJFPP_01078 | BAC0049\|bhsA/ycfR/comC\|sp\|P0AB40\|BHSA | 81.176 | 85 | 16 | 0 | 1 | 85 | 1 | 85 | 2,21E-31 | 141 | 100 | BAC0049\|bhsA/ycfR/comC\|sp\|P0AB40\|BHSA_ |
| 20006_chromosome | copA | *Phytobacter diazotrophicus* | Pd-PT1 | | EFJFPP_03211 | BAC0725\|copA\|sp\|Q59385\|COPA_ECOLI | 85.252 | 834 | 122 | 1 | 1 | 833 | 1 | 834 | 0 | 1394 | 100 | BAC0725\|copA\|sp\|Q59385\|COPA_ECOLI |
| 20006_chromosome | corA | *Phytobacter diazotrophicus* | Pd-PT1 | | EFJFPP_01339 | BAC0641\|corA\|sp\|P0A2R8\|CORA_SALTY | 95.253 | 316 | 15 | 0 | 1 | 316 | 1 | 316 | 0 | 616 | 100 | BAC0641\|corA\|sp\|P0A2R8\|CORA_SALTY |
| 20006_chromosome | corC | *Phytobacter diazotrophicus* | Pd-PT1 | | EFJFPP_02171 | BAC0088\|corC\|sp\|P0A2L3\|CORC_SALTY | 93.836 | 292 | 17 | 1 | 1 | 291 | 1 | 292 | 0 | 529 | 100 | BAC0088\|corC\|sp\|P0A2L3\|CORC_SALTY |
| 20006_chromosome | corD | *Phytobacter diazotrophicus* | Pd-PT1 | | EFJFPP_04967 | BAC0644\|corD\|sp\|Q56017\|APAG_SALTY | 84.8 | 125 | 19 | 0 | 1 | 125 | 1 | 125 | 2.34e-77 | 220 | 100 | BAC0644\|corD\|sp\|Q56017\|APAG_SALTY |
| 20006_chromosome | cpxA | *Phytobacter diazotrophicus* | Pd-PT1 | | EFJFPP_05443 | BAC0532\|cpxA\|tr\|C4WZK5\|C4WZK5_KLEPN | 94.53 | 457 | 25 | 0 | 1 | 457 | 1 | 457 | 0 | 822 | 100 | BAC0532\|cpxA\|tr\|C4WZK5\|C4WZK5_KLEPN |
| 20006_chromosome | cpxR | *Phytobacter diazotrophicus* | Pd-PT1 | | EFJFPP_05444 | BAC0533\|cpxR\|tr\|C4WZK6\|C4WZK6_KLEPN | 96.121 | 232 | 9 | 0 | 1 | 232 | 1 | 232 | 4.62e-155 | 425 | 100 | BAC0533\|cpxR\|tr\|C4WZK6\|C4WZK6_KLEPN |
| 20006_chromosome | cueR/ybbI | *Phytobacter diazotrophicus* | Pd-PT1 | | EFJFPP_03253 | BAC0105\|cueR/ybbI\|sp\|P0A9G4\|CUER_ECO | 84.328 | 134 | 21 | 0 | 1 | 134 | 1 | 134 | 2.71e-86 | 243 | 97 | BAC0105\|cueR/ybbI\|sp\|P0A9G4\|CUER_ECOL |
| 20006_chromosome | cutA | *Phytobacter diazotrophicus* | Pd-PT1 | | EFJFPP_00125 | BAC0113\|cutA\|sp\|P69488\|CUTA_ECOLI | 80.392 | 102 | 20 | 0 | 6 | 107 | 11 | 112 | 8.94e-61 | 177 | 95 | BAC0113\|cutA\|sp\|P69488\|CUTA_ECOLI |
| 20006_chromosome | cutE/lnt | *Phytobacter diazotrophicus* | Pd-PT1 | | EFJFPP_02170 | BAC0115\|cutE/lnt\|sp\|P23930\|LNT_ECOLI | 83.398 | 512 | 85 | 0 | 1 | 512 | 1 | 512 | 0 | 882 | 100 | BAC0115\|cutE/lnt\|sp\|P23930\|LNT_ECOLI |
| 20006_chromosome | dsbA | *Phytobacter diazotrophicus* | Pd-PT1 | | EFJFPP_05383 | BAC0136\|dsbA\|sp\|P0AEG4\|DSBA_ECOLI | 80.769 | 208 | 39 | 1 | 1 | 207 | 1 | 208 | 3,51E-114 | 360 | 100 | BAC0136\|dsbA\|sp\|P0AEG4\|DSBA_ECOLI |
| 20006_chromosome | dsbB | *Phytobacter diazotrophicus* | Pd-PT1 | | EFJFPP_01175 | BAC0137\|dsbB\|sp\|P0A6M2\|DSBB_ECOLI | 82.955 | 176 | 30 | 0 | 1 | 176 | 1 | 176 | 1.18e-112 | 313 | 100 | BAC0137\|dsbB\|sp\|P0A6M2\|DSBB_ECOLI |
| 20006_chromosome | dsbC | *Phytobacter diazotrophicus* | Pd-PT1 | | EFJFPP_03612 | BAC0138\|dsbC\|sp\|P0AEG6\|DSBC_ECOLI | 82.278 | 237 | 41 | 1 | 1 | 237 | 1 | 236 | 5,42E-135 | 412 | 100 | BAC0138\|dsbC\|sp\|P0AEG6\|DSBC_ECOLI |
| 20006_chromosome | emmdR | *Phytobacter diazotrophicus* | Pd-PT1 | | EFJFPP_00028 | BAC0146\|emmdR\|tr\|D5CJ69\|D5CJ69_ENTC | 89.542 | 459 | 48 | 0 | 1 | 459 | 1 | 459 | 0 | 825 | 99 | BAC0146\|emmdR\|tr\|D5CJ69\|D5CJ69_ENTCC |
| 20006_chromosome | emrA | *Phytobacter diazotrophicus* | Pd-PT1 | | EFJFPP_03868 | BAC0147\|emrA\|sp\|P27303\|EMRA_ECOLI | 83.077 | 390 | 66 | 0 | 1 | 390 | 1 | 390 | 0 | 659 | 100 | BAC0147\|emrA\|sp\|P27303\|EMRA_ECOLI |
| 20006_chromosome | emrB | *Phytobacter diazotrophicus* | Pd-PT1 | | EFJFPP_03867 | BAC0148\|emrB\|sp\|P0AEJ0\|EMRB_ECOLI | 94.024 | 502 | 30 | 0 | 1 | 502 | 1 | 502 | 0 | 939 | 98 | BAC0148\|emrB\|sp\|P0AEJ0\|EMRB_ECOLI |
| 20006_chromosome | emrD | *Phytobacter diazotrophicus* | Pd-PT1 | | EFJFPP_03343 | BAC0149\|emrD\|sp\|P31442\|EMRD_ECOLI | 82.308 | 390 | 69 | 0 | 1 | 390 | 1 | 390 | 0 | 566 | 94 | BAC0149\|emrD\|sp\|P31442\|EMRD_ECOLI |
| 20006_chromosome | emrR | *Phytobacter diazotrophicus* | Pd-PT1 | | EFJFPP_03869 | BAC0559\|emrR\|sp\|P0ACR9\|MPRA_ECOLI | 91.429 | 175 | 15 | 0 | 1 | 175 | 1 | 175 | 1,52E-105 | 335 | 99 | BAC0559\|emrR\|sp\|P0ACR9\|MPRA_ECOLI |
| 20006_chromosome | fabI | *Phytobacter diazotrophicus* | Pd-PT1 | | EFJFPP_03729 | BAC0156\|fabI\|sp\|P0AEK4\|FABI_ECOLI | 93.893 | 262 | 16 | 0 | 1 | 262 | 1 | 262 | 0 | 510 | 100 | BAC0156\|fabI\|sp\|P0AEK4\|FABI_ECOLI |
| 20006_chromosome | fieF/yiip | *Phytobacter diazotrophicus* | Pd-PT1 | | EFJFPP_05446 | BAC0167\|fieF/yiip\|sp\|P69380\|FIEF_ECOLI | 88.356 | 292 | 34 | 0 | 1 | 292 | 1 | 292 | 0 | 516 | 99 | BAC0167\|fieF/yiip\|sp\|P69380\|FIEF_ECOLI |
| 20006_chromosome | glpF | *Phytobacter diazotrophicus* | Pd-PT1 | | EFJFPP_05459 | BAC0181\|glpF\|sp\|P0AER0\|GLPF_ECOLI | 89.362 | 282 | 29 | 1 | 1 | 282 | 1 | 281 | 0 | 515 | 100 | BAC0181\|glpF\|sp\|P0AER0\|GLPF_ECOLI |
| 20006_chromosome | ibpA | *Phytobacter diazotrophicus* | Pd-PT1 | | EFJFPP_03353 | BAC0194\|ibpA\|sp\|P0C054\|IBPA_ECOLI | 94.161 | 137 | 8 | 0 | 1 | 137 | 1 | 137 | 9,34E-80 | 265 | 100 | BAC0194\|ibpA\|sp\|P0C054\|IBPA_ECOLI |
| 20006_chromosome | ibpB | *Phytobacter diazotrophicus* | Pd-PT1 | | EFJFPP_03352 | BAC0195\|ibpB\|sp\|P0C058\|IBPB_ECOLI | 80.986 | 142 | 27 | 0 | 1 | 142 | 1 | 142 | 2,54E-70 | 244 | 100 | BAC0195\|ibpB\|sp\|P0C058\|IBPB_ECOLI |
| 20006_chromosome | iclR | *Phytobacter diazotrophicus* | Pd-PT1 | | EFJFPP_04103 | BAC0196\|iclR\|sp\|P16528\|ICLR_ECOLI | 87.591 | 274 | 34 | 0 | 1 | 274 | 1 | 274 | 0 | 497 | 99 | BAC0196\|iclR\|sp\|P16528\|ICLR_ECOLI |
| 20006_chromosome | kexD | *Phytobacter diazotrophicus* | Pd-PT1 | | EFJFPP_02789 | BAC0492\|kexD\|tr\|A6TA71\|A6TA71_KLEP7 | 85.921 | 1037 | 146 | 0 | 1 | 1037 | 1 | 1037 | 0 | 1835 | 99 | BAC0492\|kexD\|tr\|A6TA71\|A6TA71_KLEP7 |
| 20006_chromosome | kpnE | *Phytobacter diazotrophicus* | Pd-PT1 | | EFJFPP_01439 | BAC0476\|kpnE\|tr\|C4X7Z3\|C4X7Z3_KLEPN | 81.667 | 120 | 22 | 0 | 1 | 120 | 1 | 120 | 1.63e-65 | 189 | 100 | BAC0476\|kpnE\|tr\|C4X7Z3\|C4X7Z3_KLEPN |
| 20006_chromosome | kpnF | *Phytobacter diazotrophicus* | Pd-PT1 | | EFJFPP_01438 | BAC0477\|kpnF\|tr\|C4X7Z4\|C4X7Z4_KLEPN | 83.486 | 109 | 18 | 0 | 1 | 109 | 1 | 109 | 6.4e-63 | 182 | 100 | BAC0477\|kpnF\|tr\|C4X7Z4\|C4X7Z4_KLEPN |
| 20006_chromosome | kpnO | *Phytobacter diazotrophicus* | Pd-PT1 | | EFJFPP_04590 | BAC0529\|kpnO\|tr\|C4XBC3\|C4XBC3_KLEPN | 82.133 | 375 | 55 | 3 | 1 | 373 | 1 | 365 | 0 | 605 | 100 | BAC0529\|kpnO\|tr\|C4XBC3\|C4XBC3_KLEPN |
| 20006_chromosome | marA | *Phytobacter diazotrophicus* | Pd-PT1 | | EFJFPP_05251 | BAC0560\|marA\|sp\|P0ACH5\|MARA_ECOLI | 92.126 | 127 | 10 | 0 | 1 | 127 | 1 | 127 | 2,63E-71 | 245 | 100 | BAC0560\|marA\|sp\|P0ACH5\|MARA_ECOLI |
| 20006_chromosome | marR | *Phytobacter diazotrophicus* | Pd-PT1 | | EFJFPP_05250 | BAC0561\|marR\|sp\|P27245\|MARR_ECOLI | 86.806 | 144 | 19 | 0 | 11 | 154 | 1 | 144 | 8.17e-94 | 263 | 94 | BAC0561\|marR\|sp\|P27245\|MARR_ECOLI |
| 20006_chromosome | mdfA/cmr | *Phytobacter diazotrophicus* | Pd-PT1 | | EFJFPP_02326 | BAC0208\|mdfA/cmr\|sp\|P0AEY8\|MDFA_ECO | 87.286 | 409 | 52 | 0 | 1 | 409 | 1 | 409 | 0 | 716 | 99 | BAC0208\|mdfA/cmr\|sp\|P0AEY8\|MDFA_ECOL |
| 20006_chromosome | mdtB/yegN | *Phytobacter diazotrophicus* | Pd-PT1 | | EFJFPP_01656 | BAC0211\|mdtB/yegN\|sp\|P76398\|MDTB_ECO | 90.192 | 1040 | 102 | 0 | 1 | 1040 | 1 | 1040 | 0 | 1837 | 100 | BAC0211\|mdtB/yegN\|sp\|P76398\|MDTB_ECOL |
| 20006_chromosome | mdtC/yegO | *Phytobacter diazotrophicus* | Pd-PT1 | | EFJFPP_01655 | BAC0212\|mdtC/yegO\|sp\|P76399\|MDTC_ECO | 89.561 | 1025 | 107 | 0 | 1 | 1025 | 1 | 1025 | 0 | 1819 | 100 | BAC0212\|mdtC/yegO\|sp\|P76399\|MDTC_ECO |
| 20006_chromosome | mdtG/yceE | *Phytobacter diazotrophicus* | Pd-PT1 | | EFJFPP_01015 | BAC0215\|mdtG/yceE\|sp\|P25744\|MDTG_ECO | 83.168 | 404 | 68 | 0 | 2 | 405 | 5 | 408 | 0 | 660 | 99 | BAC0215\|mdtG/yceE\|sp\|P25744\|MDTG_ECO |
| 20006_chromosome | mdtK/ydhE | *Phytobacter diazotrophicus* | Pd-PT1 | | EFJFPP_02687 | BAC0218\|mdtK/ydhE\|sp\|P37340\|MDTK_ECO | 89.278 | 457 | 49 | 0 | 1 | 457 | 1 | 457 | 0 | 814 | 100 | BAC0218\|mdtK/ydhE\|sp\|P37340\|MDTK_ECOL |
| 20006_chromosome | mgtA | *Phytobacter diazotrophicus* | Pd-PT1 | | EFJFPP_02294 | BAC0087\|mgtA\|sp\|P0ABB8\|ATMA_ECOLI | 85.128 | 901 | 131 | 1 | 1 | 901 | 1 | 898 | 0 | 1600 | 100 | BAC0087\|mgtA\|sp\|P0ABB8\|ATMA_ECOLI |
| 20006_chromosome | mntH/yfeP | *Phytobacter diazotrophicus* | Pd-PT1 | | EFJFPP_00844 | BAC0251\|mntH/yfeP\|sp\|P0A769\|MNTH_ECO | 90.291 | 412 | 40 | 0 | 1 | 412 | 1 | 412 | 0 | 731 | 100 | BAC0251\|mntH/yfeP\|sp\|P0A769\|MNTH_ECOL |
| 20006_chromosome | mntP/yebN | *Phytobacter diazotrophicus* | Pd-PT1 | | EFJFPP_04429 | BAC0252\|mntP/yebN\|sp\|P76264\|MNTP_ECO | 82.796 | 186 | 32 | 0 | 1 | 186 | 1 | 186 | 2.72e-113 | 316 | 99 | BAC0252\|mntP/yebN\|sp\|P76264\|MNTP_ECO |
| 20006_chromosome | mntR | *Phytobacter diazotrophicus* | Pd-PT1 | | EFJFPP_00407 | BAC0253\|mntR\|sp\|P0A9F1\|MNTR_ECOLI | 89.542 | 153 | 15 | 1 | 1 | 152 | 1 | 153 | 6,73E-81 | 269 | 97 | BAC0253\|mntR\|sp\|P0A9F1\|MNTR_ECOLI |
| 20006_chromosome | modA | *Phytobacter diazotrophicus* | Pd-PT1 | | EFJFPP_00349 | BAC0609\|modA\|sp\|P37329\|MODA_ECOLI | 83.529 | 255 | 42 | 0 | 1 | 255 | 1 | 255 | 6.3e-160 | 439 | 99 | BAC0609\|modA\|sp\|P37329\|MODA_ECOLI |
| 20006_chromosome | modB | *Phytobacter diazotrophicus* | Pd-PT1 | | EFJFPP_00350 | BAC0610\|modB\|sp\|P0AF01\|MODB_ECOLI | 91.703 | 229 | 19 | 0 | 1 | 229 | 1 | 229 | 1.23e-140 | 388 | 100 | BAC0610\|modB\|sp\|P0AF01\|MODB_ECOLI |
| 20006_chromosome | modC | *Phytobacter diazotrophicus* | Pd-PT1 | | EFJFPP_00351 | BAC0611\|modC\|sp\|P09833\|MODC_ECOLI | 85.795 | 352 | 50 | 0 | 1 | 352 | 1 | 352 | 0 | 583 | 100 | BAC0611\|modC\|sp\|P09833\|MODC_ECOLI |
| 20006_chromosome | modE | *Phytobacter diazotrophicus* | Pd-PT1 | | EFJFPP_00346 | BAC0608\|modE\|sp\|P0A9G8\|MODE_ECOLI | 82.061 | 262 | 47 | 0 | 1 | 262 | 1 | 262 | 1.69e-141 | 393 | 100 | BAC0608\|modE\|sp\|P0A9G8\|MODE_ECOLI |
| 20006_chromosome | nfsA | *Phytobacter diazotrophicus* | Pd-PT1 | | EFJFPP_02342 | BAC0540\|nfsA\|sp\|P17117\|NFSA_ECOLI | 81.667 | 240 | 44 | 0 | 1 | 240 | 1 | 240 | 3,13E-128 | 398 | 100 | BAC0540\|nfsA\|sp\|P17117\|NFSA_ECOLI |
| 20006_chromosome | nikA | *Phytobacter diazotrophicus* | Pd-PT1 | | EFJFPP_00774 | BAC0270\|nikA\|sp\|P33590\|NIKA_ECOLI | 80.88 | 523 | 100 | 0 | 1 | 523 | 2 | 524 | 0 | 899 | 100 | BAC0270\|nikA\|sp\|P33590\|NIKA_ECOLI |
| 20006_chromosome | nikB | *Phytobacter diazotrophicus* | Pd-PT1 | | EFJFPP_00775 | BAC0271\|nikB\|sp\|P33591\|NIKB_ECOLI | 84.076 | 314 | 50 | 0 | 1 | 314 | 1 | 314 | 0 | 548 | 100 | BAC0271\|nikB\|sp\|P33591\|NIKB_ECOLI |
| 20006_chromosome | nikC | *Phytobacter diazotrophicus* | Pd-PT1 | | EFJFPP_00776 | BAC0272\|nikC\|sp\|P0AFA9\|NIKC_ECOLI | 84.477 | 277 | 43 | 0 | 1 | 277 | 1 | 277 | 5.59e-163 | 449 | 100 | BAC0272\|nikC\|sp\|P0AFA9\|NIKC_ECOLI |
| 20006_chromosome | nikR | *Phytobacter diazotrophicus* | Pd-PT1 | | EFJFPP_00779 | BAC0275\|nikR\|sp\|P0A6Z6\|NIKR_ECOLI | 81.818 | 132 | 24 | 0 | 1 | 132 | 1 | 132 | 2.55e-68 | 198 | 89 | BAC0275\|nikR\|sp\|P0A6Z6\|NIKR_ECOLI |
| 20006_chromosome | oqxA | *Phytobacter diazotrophicus* | Pd-PT1 | | EFJFPP_04283 | BAC0294\|oqxA\|tr\|Q69HW3\|Q69HW3_ECOL | 90.537 | 391 | 37 | 0 | 1 | 391 | 1 | 391 | 0 | 684 | 100 | BAC0294\|oqxA\|tr\|Q69HW3\|Q69HW3_ECOLX |
| 20006_chromosome | oqxB | *Phytobacter diazotrophicus* | Pd-PT1 | | EFJFPP_04282 | BAC0295\|oqxB\|tr\|Q69HW2\|Q69HW2_ECOL | 96.952 | 1050 | 32 | 0 | 1 | 1050 | 1 | 1050 | 0 | 2056 | 100 | BAC0295\|oqxB\|tr\|Q69HW2\|Q69HW2_ECOLX |
| 20006_chromosome | ostA/lptD | *Phytobacter diazotrophicus* | Pd-PT1 | | EFJFPP_04963 | BAC0296\|ostA/lptD\|sp\|P31554\|LPTD_ECOLI | 82.398 | 784 | 134 | 3 | 9 | 788 | 1 | 784 | 0 | 1366 | 99 | BAC0296\|ostA/lptD\|sp\|P31554\|LPTD_ECOLI |
| 20006_chromosome | oxyRkp | *Phytobacter diazotrophicus* | Pd-PT1 | | EFJFPP_05495 | BAC0536\|oxyRkp\|tr\|C4WZN6\|C4WZN6_KLE | 97.705 | 305 | 7 | 0 | 1 | 305 | 1 | 305 | 0 | 611 | 100 | BAC0536\|oxyRkp\|tr\|C4WZN6\|C4WZN6_KLEP |
| 20006_chromosome | pcoA | *Phytobacter diazotrophicus* | Pd-PT1 | | EFJFPP_00523 | BAC0303\|pcoA\|sp\|Q47452\|PCOA_ECOLX | 100 | 605 | 0 | 0 | 1 | 605 | 1 | 605 | 0 | 1255 | 100 | BAC0303\|pcoA\|sp\|Q47452\|PCOA_ECOLX |
| 20006_chromosome | pcoB | *Phytobacter diazotrophicus* | Pd-PT1 | | EFJFPP_00522 | BAC0304\|pcoB\|sp\|Q47453\|PCOB_ECOLX | 100 | 296 | 0 | 0 | 3 | 298 | 1 | 296 | 0 | 609 | 99 | BAC0304\|pcoB\|sp\|Q47453\|PCOB_ECOLX |
| 20006_chromosome | pcoC | *Phytobacter diazotrophicus* | Pd-PT1 | | EFJFPP_00521 | BAC0305\|pcoC\|sp\|Q47454\|PCOC_ECOLX | 100 | 126 | 0 | 0 | 1 | 126 | 1 | 126 | 1,04E-75 | 256 | 100 | BAC0305\|pcoC\|sp\|Q47454\|PCOC_ECOLX |
| 20006_chromosome | pcoD | *Phytobacter diazotrophicus* | Pd-PT1 | | EFJFPP_00520 | BAC0306\|pcoD\|sp\|Q47455\|PCOD_ECOLX | 99.676 | 309 | 1 | 0 | 1 | 309 | 1 | 309 | 0 | 611 | 100 | BAC0306\|pcoD\|sp\|Q47455\|PCOD_ECOLX |
| 20006_chromosome | pcoE | *Phytobacter diazotrophicus* | Pd-PT1 | | EFJFPP_00517 | BAC0307\|pcoE\|sp\|Q47459\|PCOE_ECOLX | 90.972 | 144 | 13 | 0 | 1 | 144 | 1 | 144 | 1.94e-83 | 237 | 100 | BAC0307\|pcoE\|sp\|Q47459\|PCOE_ECOLX |
| 20006_chromosome | pcoR | *Phytobacter diazotrophicus* | Pd-PT1 | | EFJFPP_00519 | BAC0308\|pcoR\|sp\|Q47456\|PCOR_ECOLX | 99.558 | 226 | 1 | 0 | 1 | 226 | 1 | 226 | 4.31e-167 | 455 | 100 | BAC0308\|pcoR\|sp\|Q47456\|PCOR_ECOLX |
| 20006_chromosome | pcoS | *Phytobacter diazotrophicus* | Pd-PT1 | | EFJFPP_00518 | BAC0309\|pcoS\|sp\|Q47457\|PCOS_ECOLX | 98.712 | 466 | 6 | 0 | 1 | 466 | 1 | 466 | 0 | 945 | 100 | BAC0309\|pcoS\|sp\|Q47457\|PCOS_ECOLX |
| 20006_chromosome | phoB | *Phytobacter diazotrophicus* | Pd-PT1 | | EFJFPP_01096 | BAC0530\|phoB\|tr\|C4X6T6\|C4X6T6_KLEPN | 90.991 | 222 | 20 | 0 | 1 | 222 | 15 | 236 | 3,26E-136 | 417 | 99 | BAC0530\|phoB\|tr\|C4X6T6\|C4X6T6_KLEPN |
| 20006_chromosome | phoR | *Phytobacter diazotrophicus* | Pd-PT1 | | EFJFPP_01095 | BAC0531\|phoR\|tr\|C4X6T5\|C4X6T5_KLEPN | 81.59 | 478 | 87 | 1 | 1 | 477 | 5 | 482 | 0 | 827 | 99 | BAC0531\|phoR\|tr\|C4X6T5\|C4X6T5_KLEPN |
| 20006_chromosome | pitA | *Phytobacter diazotrophicus* | Pd-PT1 | | EFJFPP_00712 | BAC0312\|pitA\|sp\|P0AFJ7\|PITA_ECOLI | 85.972 | 499 | 69 | 1 | 1 | 498 | 1 | 499 | 0 | 845 | 100 | BAC0312\|pitA\|sp\|P0AFJ7\|PITA_ECOLI |
| 20006_chromosome | pstA | *Phytobacter diazotrophicus* | Pd-PT1 | | EFJFPP_03383 | BAC0315\|pstA\|sp\|P07654\|PSTA_ECOLI | 91.525 | 295 | 25 | 0 | 1 | 295 | 1 | 295 | 0 | 544 | 100 | BAC0315\|pstA\|sp\|P07654\|PSTA_ECOLI |
| 20006_chromosome | pstB | *Phytobacter diazotrophicus* | Pd-PT1 | | EFJFPP_03382 | BAC0316\|pstB\|sp\|P0AAH0\|PSTB_ECOLI | 97.276 | 257 | 7 | 0 | 1 | 257 | 1 | 257 | 0 | 526 | 100 | BAC0316\|pstB\|sp\|P0AAH0\|PSTB_ECOLI |
| 20006_chromosome | pstC | *Phytobacter diazotrophicus* | Pd-PT1 | | EFJFPP_03384 | BAC0317\|pstC\|sp\|P0AGH8\|PSTC_ECOLI | 94.984 | 319 | 16 | 0 | 1 | 319 | 1 | 319 | 0 | 594 | 100 | BAC0317\|pstC\|sp\|P0AGH8\|PSTC_ECOLI |
| 20006_chromosome | pstS | *Phytobacter diazotrophicus* | Pd-PT1 | | EFJFPP_03385 | BAC0318\|pstS\|sp\|P0AG82\|PSTS_ECOLI | 87.861 | 346 | 42 | 0 | 1 | 346 | 1 | 346 | 0 | 602 | 100 | BAC0318\|pstS\|sp\|P0AG82\|PSTS_ECOLI |
| 20006_chromosome | rcnR/yohL | *Phytobacter diazotrophicus* | Pd-PT1 | | EFJFPP_03000 | BAC0332\|rcnR/yohL\|sp\|P64530\|RCNR_ECO | 87.778 | 90 | 11 | 0 | 1 | 90 | 1 | 90 | 2,23E-39 | 161 | 100 | BAC0332\|rcnR/yohL\|sp\|P64530\|RCNR_ECOL |
| 20006_chromosome | robA | *Phytobacter diazotrophicus* | Pd-PT1 | | EFJFPP_05039 | BAC0334\|robA\|sp\|P0ACI0\|ROB_ECOLI | 81.315 | 289 | 54 | 0 | 1 | 289 | 1 | 289 | 2,26E-164 | 494 | 100 | BAC0334\|robA\|sp\|P0ACI0\|ROB_ECOLI |
| 20006_chromosome | rpoS | *Phytobacter diazotrophicus* | Pd-PT1 | | EFJFPP_01291 | BAC0335\|rpoS\|sp\|P35540\|RPOS_SHIFL | 98.788 | 330 | 4 | 0 | 1 | 330 | 1 | 330 | 0 | 652 | 100 | BAC0335\|rpoS\|sp\|P35540\|RPOS_SHIFL |
| 20006_chromosome | silA | *Phytobacter diazotrophicus* | Pd-PT1 | | EFJFPP_00530 | BAC0341\|silA\|sp\|Q9ZHC9\|SILA_SALTM | 99.332 | 1048 | 7 | 0 | 1 | 1048 | 1 | 1048 | 0 | 2106 | 100 | BAC0341\|silA\|sp\|Q9ZHC9\|SILA_SALTM |
| 20006_chromosome | silB | *Phytobacter diazotrophicus* | Pd-PT1 | | EFJFPP_00531 | BAC0342\|silB\|sp\|Q9ZHD0\|SILB_SALTM | 96.279 | 430 | 16 | 0 | 1 | 430 | 1 | 430 | 0 | 858 | 100 | BAC0342\|silB\|sp\|Q9ZHD0\|SILB_SALTM |
| 20006_chromosome | silC | *Phytobacter diazotrophicus* | Pd-PT1 | | EFJFPP_00533 | BAC0343\|silC\|sp\|Q9ZHD2\|SILC_SALTM | 96.746 | 461 | 15 | 0 | 1 | 461 | 1 | 461 | 0 | 908 | 100 | BAC0343\|silC\|sp\|Q9ZHD2\|SILC_SALTM |
| 20006_chromosome | silE | *Phytobacter diazotrophicus* | Pd-PT1 | | EFJFPP_00536 | BAC0344\|silE\|sp\|Q9Z4N3\|SILE_SALTM | 80.42 | 143 | 28 | 0 | 1 | 143 | 1 | 143 | 1.19e-84 | 239 | 100 | BAC0344\|silE\|sp\|Q9Z4N3\|SILE_SALTM |
| 20006_chromosome | silF | *Phytobacter diazotrophicus* | Pd-PT1 | | EFJFPP_00532 | tr\|R4WBT7\|R4WBT7_KLEPN | 97.436 | 117 | 3 | 0 | 1 | 117 | 1 | 117 | 1.37e-82 | 232 | 100 | tr\|R4WBT7\|R4WBT7_KLEPN |
| 20006_chromosome | silP | *Phytobacter diazotrophicus* | Pd-PT1 | | EFJFPP_00528 | BAC0346\|silP\|sp\|Q9ZHC7\|SILP_SALTM | 98.157 | 814 | 14 | 1 | 1 | 813 | 11 | 824 | 0 | 1625 | 100 | BAC0346\|silP\|sp\|Q9ZHC7\|SILP_SALTM |
| 20006_chromosome | silR | *Phytobacter diazotrophicus* | Pd-PT1 | | EFJFPP_00534 | BAC0347\|silR\|sp\|Q9ZHD3\|SILR_SALTM | 92.982 | 228 | 14 | 2 | 1 | 226 | 1 | 228 | 1,07E-136 | 419 | 100 | BAC0347\|silR\|sp\|Q9ZHD3\|SILR_SALTM |
| 20006_chromosome | silS | *Phytobacter diazotrophicus* | Pd-PT1 | | EFJFPP_00535 | BAC0348\|silS\|sp\|Q9ZHD4\|SILS_SALTM | 92.713 | 494 | 32 | 3 | 1 | 490 | 1 | 494 | 0 | 922 | 99 | BAC0348\|silS\|sp\|Q9ZHD4\|SILS_SALTM |
| 20006_chromosome | smdA | *Phytobacter diazotrophicus* | Pd-PT1 | | EFJFPP_02881 | BAC0353\|smdA\|tr\|A7VN01\|A7VN01_SERMA | 81.261 | 587 | 110 | 0 | 1 | 587 | 1 | 587 | 0 | 951 | 100 | BAC0353\|smdA\|tr\|A7VN01\|A7VN01_SERMA |
| 20006_chromosome | sodA | *Phytobacter diazotrophicus* | Pd-PT1 | | EFJFPP_05439 | BAC0368\|sodA\|sp\|P00448\|SODM_ECOLI | 97.087 | 206 | 6 | 0 | 1 | 206 | 1 | 206 | 1,32E-136 | 417 | 100 | BAC0368\|sodA\|sp\|P00448\|SODM_ECOLI |

| | | | | | | | | | | | | | | | | | |
|---|---|---|---|---|---|---|---|---|---|---|---|---|---|---|---|---|---|
| 20006_chromosome | sodB | *Phytobacter diazotrophicus* | Pd-PT1 | EFJFPP_02698 | BAC0707\|sodB\|sp\|P0AGD3\|SODF_ECOLI | 90.674 | 193 | 18 | 0 | 1 | 193 | 1 | 193 | 2,05E-117 | 367 | 100 | BAC0707\|sodB\|sp\|P0AGD3\|SODF_ECOLI |
| 20006_chromosome | soxR | *Phytobacter diazotrophicus* | Pd-PT1 | EFJFPP_04041 | BAC0370\|soxR\|sp\|P0ACS2\|SOXR_ECOLI | 88.816 | 152 | 17 | 0 | 1 | 152 | 1 | 152 | 7,89E-86 | 281 | 100 | BAC0370\|soxR\|sp\|P0ACS2\|SOXR_ECOLI |
| 20006_chromosome | soxS | *Phytobacter diazotrophicus* | Pd-PT1 | EFJFPP_04042 | BAC0371\|soxS\|sp\|P0A9E2\|SOXS_ECOLI | 90.476 | 105 | 10 | 0 | 1 | 105 | 1 | 105 | 3.8e-69 | 197 | 98 | BAC0371\|soxS\|sp\|P0A9E2\|SOXS_ECOLI |
| 20006_chromosome | sugE | *Phytobacter diazotrophicus* | Pd-PT1 | EFJFPP_00110 | BAC0378\|sugE\|sp\|P69937\|SUGE_ECOLI | 87.5 | 104 | 13 | 0 | 1 | 104 | 1 | 104 | 3.32e-59 | 172 | 99 | BAC0378\|sugE\|sp\|P69937\|SUGE_ECOLI |
| 20006_chromosome | tolC | *Phytobacter diazotrophicus* | Pd-PT1 | EFJFPP_02003 | BAC0393\|tolC\|sp\|P02930\|TOLC_ECOLI | 86.57 | 484 | 61 | 2 | 1 | 480 | 1 | 484 | 0 | 825 | 99 | BAC0393\|tolC\|sp\|P02930\|TOLC_ECOLI |
| 20006_chromosome | ychH | *Phytobacter diazotrophicus* | Pd-PT1 | EFJFPP_05357 | BAC0434\|ychH\|sp\|P0AB49\|YCHH_ECOLI | 88.043 | 92 | 10 | 1 | 1 | 91 | 1 | 92 | 9,57E-32 | 140 | 100 | BAC0434\|ychH\|sp\|P0AB49\|YCHH_ECOLI |
| 20006_chromosome | yieF | *Phytobacter diazotrophicus* | Pd-PT1 | EFJFPP_03375 | BAC0541\|yieF\|sp\|P0AGE6\|YIEF_ECOLI | 86.631 | 187 | 25 | 0 | 1 | 187 | 1 | 187 | 2.32e-122 | 338 | 99 | BAC0541\|yieF\|sp\|P0AGE6\|YIEF_ECOLI |
| 20006_chromosome | zntR/yhdM | *Phytobacter diazotrophicus* | Pd-PT1 | EFJFPP_03833 | BAC0462\|zntR/yhdM\|sp\|P0ACS5\|ZNTR_EC | 86.861 | 137 | 18 | 0 | 1 | 137 | 1 | 137 | 9.85e-90 | 252 | 99 | BAC0462\|zntR/yhdM\|sp\|P0ACS5\|ZNTR_ECO |
| 20006_chromosome | znuB/yebI | *Phytobacter diazotrophicus* | Pd-PT1 | EFJFPP_04384 | BAC0464\|znuB/yebI\|sp\|P39832\|ZNUB_ECO | 93.103 | 261 | 18 | 0 | 1 | 261 | 1 | 261 | 2,35E-158 | 476 | 100 | BAC0464\|znuB/yebI\|sp\|P39832\|ZNUB_ECOL |
| 20006_chromosome | znuC/yebM | *Phytobacter diazotrophicus* | Pd-PT1 | EFJFPP_04385 | BAC0465\|znuC/yebM\|sp\|P0A9X1\|ZNUC_EC | 88 | 250 | 30 | 0 | 1 | 250 | 1 | 250 | 2,53E-148 | 450 | 99 | BAC0465\|znuC/yebM\|sp\|P0A9X1\|ZNUC_EC |
| 20006_chromosome | zraR/hydH | *Phytobacter diazotrophicus* | Pd-PT1 | EFJFPP_02081 | BAC0467\|zraR/hydH\|sp\|P14375\|ZRAR_EC | 83.296 | 443 | 72 | 1 | 1 | 443 | 1 | 441 | 0 | 745 | 100 | BAC0467\|zraR/hydH\|sp\|P14375\|ZRAR_ECOL |
| 20006_chromosome | zupT/ygiE | *Phytobacter diazotrophicus* | Pd-PT1 | EFJFPP_01999 | BAC0469\|zupT/ygiE\|sp\|P0A8H3\|ZUPT_ECO | 88.803 | 259 | 27 | 1 | 1 | 259 | 1 | 257 | 9,00E-142 | 431 | 100 | BAC0469\|zupT/ygiE\|sp\|P0A8H3\|ZUPT_ECOL |
| 20006_chromosome | zur/yjbK | *Phytobacter diazotrophicus* | Pd-PT1 | EFJFPP_04062 | BAC0470\|zur/yjbK\|sp\|P0AC51\|ZUR_ECOLI | 88.304 | 171 | 20 | 0 | 1 | 171 | 1 | 171 | 2.17e-114 | 317 | 100 | BAC0470\|zur/yjbK\|sp\|P0AC51\|ZUR_ECOLI |
| 20165_chromosome | acrA | *Phytobacter diazotrophicus* | | BAPHDG_02474 | BAC0005\|acrA\|sp\|P0AE06\|ACRA_ECOLI | 84.171 | 398 | 62 | 1 | 1 | 398 | 1 | 397 | 0 | 642 | 100 | BAC0005\|acrA\|sp\|P0AE06\|ACRA_ECOLI |
| 20165_chromosome | acrB | *Phytobacter diazotrophicus* | | BAPHDG_02475 | BAC0006\|acrB\|sp\|P31224\|ACRB_ECOLI | 89.323 | 1049 | 112 | 0 | 1 | 1049 | 1 | 1049 | 0 | 1909 | 100 | BAC0006\|acrB\|sp\|P31224\|ACRB_ECOLI |
| 20165_chromosome | acrD | *Phytobacter diazotrophicus* | | BAPHDG_04045 | BAC0563\|acrD\|tr\|Q8ZN77\|Q8ZN77_SALTY | 90.821 | 1035 | 95 | 0 | 1 | 1035 | 1 | 1035 | 0 | 1948 | 99 | BAC0563\|acrD\|tr\|Q8ZN77\|Q8ZN77_SALTY |
| 20165_chromosome | actP/yjcG | *Phytobacter diazotrophicus* | | BAPHDG_03031 | BAC0564\|actP/yjcG\|sp\|P32705\|ACTP_ECOL | 90.893 | 549 | 50 | 0 | 1 | 549 | 1 | 549 | 0 | 1010 | 100 | BAC0564\|actP/yjcG\|sp\|P32705\|ACTP_ECOLI |
| 20165_chromosome | arsB | *Phytobacter diazotrophicus* | | BAPHDG_00683 | BAC0577\|arsB\|sp\|P74985\|ARSB_YEREN | 90.21 | 429 | 42 | 0 | 1 | 429 | 1 | 429 | 0 | 761 | 100 | BAC0577\|arsB\|sp\|P74985\|ARSB_YEREN |
| 20165_chromosome | arsC | *Phytobacter diazotrophicus* | | BAPHDG_00684 | BAC0584\|arsC\|sp\|O50595\|ARSC_ACIMA | 83.688 | 141 | 23 | 0 | 1 | 141 | 1 | 141 | 8.91e-92 | 258 | 100 | BAC0584\|arsC\|sp\|O50595\|ARSC_ACIMA |
| 20165_chromosome | arsC | *Phytobacter diazotrophicus* | | BAPHDG_01377 | BAC0584\|arsC\|sp\|O50595\|ARSC_ACIMA | 92.199 | 141 | 11 | 0 | 1 | 141 | 1 | 141 | 3,26E-80 | 269 | 100 | BAC0584\|arsC\|sp\|O50595\|ARSC_ACIMA |
| 20165_chromosome | arsH | *Phytobacter diazotrophicus* | | BAPHDG_00681 | BAC0034\|arsH\|tr\|E8PS81\|E8PS81_YERPE | 92.241 | 232 | 18 | 0 | 1 | 232 | 1 | 232 | 2,56E-148 | 448 | 100 | BAC0034\|arsH\|tr\|E8PS81\|E8PS81_YERPE |
| 20165_chromosome | arsR | *Phytobacter diazotrophicus* | | BAPHDG_00682 | BAC0588\|arsR\|tr\|P74986\|P74986_YEREN | 81.188 | 101 | 18 | 1 | 1 | 100 | 1 | 101 | 1.53e-58 | 171 | 94 | BAC0588\|arsR\|tr\|P74986\|P74986_YEREN |
| 20165_chromosome | baeR | *Phytobacter diazotrophicus* | | BAPHDG_01149 | BAC0039\|baeR\|sp\|P69228\|BAER_ECOLI | 93.333 | 240 | 16 | 0 | 1 | 240 | 1 | 240 | 2,21E-152 | 459 | 100 | BAC0039\|baeR\|sp\|P69228\|BAER_ECOLI |
| 20165_chromosome | bcr | *Phytobacter diazotrophicus* | | BAPHDG_01238 | BAC0041\|bcr\|sp\|P28246\|BCR_ECOLI | 85.859 | 396 | 56 | 0 | 1 | 396 | 1 | 396 | 0 | 662 | 99 | BAC0041\|bcr\|sp\|P28246\|BCR_ECOLI |
| 20165_chromosome | bhsA/ycfR/com | *Phytobacter diazotrophicus* | | BAPHDG_03305 | BAC0049\|bhsA/ycfR/comC\|sp\|P0AB40\|BHSA | 80 | 85 | 17 | 0 | 1 | 85 | 1 | 85 | 3,83E-31 | 140 | 100 | BAC0049\|bhsA/ycfR/comC\|sp\|P0AB40\|BHSA_ |
| 20165_chromosome | copA | *Phytobacter diazotrophicus* | | BAPHDG_02453 | BAC0725\|copA\|sp\|Q59385\|COPA_ECOLI | 85.132 | 834 | 123 | 1 | 1 | 833 | 1 | 834 | 0 | 1393 | 100 | BAC0725\|copA\|sp\|Q59385\|COPA_ECOLI |
| 20165_chromosome | corA | *Phytobacter diazotrophicus* | | BAPHDG_03186 | BAC0641\|corA\|sp\|P0A2R8\|CORA_SALTY | 95.253 | 316 | 15 | 0 | 1 | 316 | 1 | 316 | 0 | 616 | 100 | BAC0641\|corA\|sp\|P0A2R8\|CORA_SALTY |
| 20165_chromosome | corC | *Phytobacter diazotrophicus* | | BAPHDG_00669 | BAC0088\|corC\|sp\|P0A2L3\|CORC_SALTY | 93.836 | 292 | 17 | 1 | 1 | 291 | 1 | 292 | 0 | 529 | 100 | BAC0088\|corC\|sp\|P0A2L3\|CORC_SALTY |
| 20165_chromosome | corD | *Phytobacter diazotrophicus* | | BAPHDG_04190 | BAC0644\|corD\|sp\|Q56017\|APAG_SALTY | 85.6 | 125 | 18 | 0 | 1 | 125 | 1 | 125 | 1,25E-61 | 221 | 100 | BAC0644\|corD\|sp\|Q56017\|APAG_SALTY |
| 20165_chromosome | cpxA | *Phytobacter diazotrophicus* | | BAPHDG_04817 | BAC0532\|cpxA\|tr\|C4WZK5\|C4WZK5_KLEPN | 94.53 | 457 | 25 | 0 | 1 | 457 | 1 | 457 | 0 | 822 | 100 | BAC0532\|cpxA\|tr\|C4WZK5\|C4WZK5_KLEPN |
| 20165_chromosome | cpxR | *Phytobacter diazotrophicus* | | BAPHDG_04818 | BAC0533\|cpxR\|tr\|C4WZK6\|C4WZK6_KLEPN | 96.121 | 232 | 9 | 0 | 1 | 232 | 1 | 232 | 4.62e-155 | 425 | 100 | BAC0533\|cpxR\|tr\|C4WZK6\|C4WZK6_KLEPN |
| 20165_chromosome | cueR/ybbI | *Phytobacter diazotrophicus* | | BAPHDG_02452 | BAC0105\|cueR/ybbI\|sp\|P0A9G4\|CUER_EC | 84.328 | 134 | 21 | 0 | 1 | 134 | 1 | 134 | 2.71e-86 | 243 | 97 | BAC0105\|cueR/ybbI\|sp\|P0A9G4\|CUER_ECO |
| 20165_chromosome | cutA | *Phytobacter diazotrophicus* | | BAPHDG_00551 | BAC0113\|cutA\|sp\|P69488\|CUTA_ECOLI | 80.392 | 102 | 20 | 0 | 6 | 107 | 11 | 112 | 8.94e-61 | 177 | 95 | BAC0113\|cutA\|sp\|P69488\|CUTA_ECOLI |
| 20165_chromosome | cutE/lnt | *Phytobacter diazotrophicus* | | BAPHDG_00668 | BAC0115\|cutE/lnt\|sp\|P23930\|LNT_ECOLI | 83.203 | 512 | 86 | 0 | 1 | 512 | 1 | 512 | 0 | 880 | 100 | BAC0115\|cutE/lnt\|sp\|P23930\|LNT_ECOLI |
| 20165_chromosome | dsbA | *Phytobacter diazotrophicus* | | BAPHDG_04747 | BAC0136\|dsbA\|sp\|P0AEG4\|DSBA_ECOLI | 80.769 | 208 | 39 | 1 | 1 | 207 | 1 | 208 | 3,51E-114 | 360 | 100 | BAC0136\|dsbA\|sp\|P0AEG4\|DSBA_ECOLI |
| 20165_chromosome | dsbB | *Phytobacter diazotrophicus* | | BAPHDG_01584 | BAC0137\|dsbB\|sp\|P0A6M2\|DSBB_ECOLI | 82.955 | 176 | 30 | 0 | 1 | 176 | 1 | 176 | 1,57E-96 | 313 | 100 | BAC0137\|dsbB\|sp\|P0A6M2\|DSBB_ECOLI |
| 20165_chromosome | dsbC | *Phytobacter diazotrophicus* | | BAPHDG_01997 | BAC0138\|dsbC\|sp\|P0AEG6\|DSBC_ECOLI | 82.278 | 237 | 41 | 1 | 1 | 237 | 1 | 236 | 1.87e-149 | 411 | 100 | BAC0138\|dsbC\|sp\|P0AEG6\|DSBC_ECOLI |
| 20165_chromosome | emmdR | *Phytobacter diazotrophicus* | | BAPHDG_04840 | BAC0146\|emmdR\|tr\|D5CJ69\|D5CJ69_ENTC | 89.76 | 459 | 47 | 0 | 1 | 459 | 1 | 459 | 0 | 827 | 99 | BAC0146\|emmdR\|tr\|D5CJ69\|D5CJ69_ENTC |
| 20165_chromosome | emrA | *Phytobacter diazotrophicus* | | BAPHDG_04700 | BAC0147\|emrA\|sp\|P27303\|EMRA_ECOLI | 82.821 | 390 | 67 | 0 | 1 | 390 | 1 | 390 | 0 | 657 | 100 | BAC0147\|emrA\|sp\|P27303\|EMRA_ECOLI |
| 20165_chromosome | emrB | *Phytobacter diazotrophicus* | | BAPHDG_04701 | BAC0148\|emrB\|sp\|P0AEJ0\|EMRB_ECOLI | 93.825 | 502 | 31 | 0 | 1 | 502 | 1 | 502 | 0 | 938 | 98 | BAC0148\|emrB\|sp\|P0AEJ0\|EMRB_ECOLI |
| 20165_chromosome | emrD | *Phytobacter diazotrophicus* | | BAPHDG_03485 | BAC0149\|emrD\|sp\|P31442\|EMRD_ECOLI | 82.308 | 390 | 69 | 0 | 1 | 390 | 1 | 390 | 0 | 566 | 94 | BAC0149\|emrD\|sp\|P31442\|EMRD_ECOLI |
| 20165_chromosome | emrR | *Phytobacter diazotrophicus* | | BAPHDG_04699 | BAC0559\|emrR\|sp\|P0ACR9\|MPRA_ECOLI | 91.429 | 175 | 15 | 0 | 1 | 175 | 1 | 175 | 1,52E-105 | 335 | 99 | BAC0559\|emrR\|sp\|P0ACR9\|MPRA_ECOLI |
| 20165_chromosome | fabI | *Phytobacter diazotrophicus* | | BAPHDG_00898 | BAC0156\|fabI\|sp\|P0AEK4\|FABI_ECOLI | 93.893 | 262 | 16 | 0 | 1 | 262 | 1 | 262 | 0 | 510 | 100 | BAC0156\|fabI\|sp\|P0AEK4\|FABI_ECOLI |
| 20165_chromosome | fieF/yiip | *Phytobacter diazotrophicus* | | BAPHDG_03130 | BAC0167\|fieF/yiip\|sp\|P69380\|FIEF_ECOLI | 88.356 | 292 | 34 | 0 | 1 | 292 | 1 | 292 | 0 | 516 | 99 | BAC0167\|fieF/yiip\|sp\|P69380\|FIEF_ECOLI |
| 20165_chromosome | glpF | *Phytobacter diazotrophicus* | | BAPHDG_03117 | BAC0181\|glpF\|sp\|P0AER0\|GLPF_ECOLI | 89.362 | 282 | 29 | 1 | 1 | 282 | 1 | 281 | 0 | 515 | 100 | BAC0181\|glpF\|sp\|P0AER0\|GLPF_ECOLI |
| 20165_chromosome | ibpA | *Phytobacter diazotrophicus* | | BAPHDG_03475 | BAC0194\|ibpA\|sp\|P0C054\|IBPA_ECOLI | 94.161 | 137 | 8 | 0 | 1 | 137 | 1 | 137 | 9,34E-80 | 265 | 100 | BAC0194\|ibpA\|sp\|P0C054\|IBPA_ECOLI |
| 20165_chromosome | ibpB | *Phytobacter diazotrophicus* | | BAPHDG_03476 | BAC0195\|ibpB\|sp\|P0C058\|IBPB_ECOLI | 80.986 | 142 | 27 | 0 | 1 | 142 | 1 | 142 | 2,54E-70 | 244 | 100 | BAC0195\|ibpB\|sp\|P0C058\|IBPB_ECOLI |
| 20165_chromosome | iclR | *Phytobacter diazotrophicus* | | BAPHDG_02961 | BAC0196\|iclR\|sp\|P16528\|ICLR_ECOLI | 87.591 | 274 | 34 | 0 | 1 | 274 | 1 | 274 | 0 | 497 | 99 | BAC0196\|iclR\|sp\|P16528\|ICLR_ECOLI |
| 20165_chromosome | kexD | *Phytobacter diazotrophicus* | | BAPHDG_02739 | BAC0492\|kexD\|tr\|A6TA71\|A6TA71_KLEP7 | 86.017 | 1037 | 145 | 0 | 1 | 1037 | 1 | 1037 | 0 | 1838 | 99 | BAC0492\|kexD\|tr\|A6TA71\|A6TA71_KLEP7 |
| 20165_chromosome | kpnE | *Phytobacter diazotrophicus* | | BAPHDG_01398 | BAC0476\|kpnE\|tr\|C4X7Z3\|C4X7Z3_KLEPN | 81.667 | 120 | 22 | 0 | 1 | 120 | 1 | 120 | 1.63e-65 | 189 | 100 | BAC0476\|kpnE\|tr\|C4X7Z3\|C4X7Z3_KLEPN |
| 20165_chromosome | kpnF | *Phytobacter diazotrophicus* | | BAPHDG_01399 | BAC0477\|kpnF\|tr\|C4X7Z4\|C4X7Z4_KLEPN | 83.486 | 109 | 18 | 0 | 1 | 109 | 1 | 109 | 6.4e-63 | 182 | 100 | BAC0477\|kpnF\|tr\|C4X7Z4\|C4X7Z4_KLEPN |
| 20165_chromosome | kpnO | *Phytobacter diazotrophicus* | | BAPHDG_01257 | BAC0529\|kpnO\|tr\|C4XBC3\|C4XBC3_KLEPN | 82.667 | 375 | 53 | 3 | 1 | 373 | 1 | 365 | 0 | 607 | 100 | BAC0529\|kpnO\|tr\|C4XBC3\|C4XBC3_KLEPN |
| 20165_chromosome | marA | *Phytobacter diazotrophicus* | | BAPHDG_00735 | BAC0560\|marA\|sp\|P0ACH5\|MARA_ECOLI | 92.126 | 127 | 10 | 0 | 1 | 127 | 1 | 127 | 2,63E-71 | 245 | 100 | BAC0560\|marA\|sp\|P0ACH5\|MARA_ECOLI |
| 20165_chromosome | marR | *Phytobacter diazotrophicus* | | BAPHDG_00736 | BAC0561\|marR\|sp\|P27245\|MARR_ECOLI | 87.5 | 144 | 18 | 0 | 11 | 154 | 1 | 144 | 5,68E-79 | 266 | 94 | BAC0561\|marR\|sp\|P27245\|MARR_ECOLI |
| 20165_chromosome | mdfA/cmr | *Phytobacter diazotrophicus* | | BAPHDG_00100 | BAC0208\|mdfA/cmr\|sp\|P0AEY8\|MDFA_ECO | 87.286 | 409 | 52 | 0 | 1 | 409 | 1 | 409 | 0 | 716 | 99 | BAC0208\|mdfA/cmr\|sp\|P0AEY8\|MDFA_ECOL |
| 20165_chromosome | mdtB/yegN | *Phytobacter diazotrophicus* | | BAPHDG_01145 | BAC0211\|mdtB/yegN\|sp\|P76398\|MDTB_EC | 90.288 | 1040 | 101 | 0 | 1 | 1040 | 1 | 1040 | 0 | 1839 | 100 | BAC0211\|mdtB/yegN\|sp\|P76398\|MDTB_ECO |
| 20165_chromosome | mdtC/yegO | *Phytobacter diazotrophicus* | | BAPHDG_01146 | BAC0212\|mdtC/yegO\|sp\|P76399\|MDTC_EC | 89.756 | 1025 | 105 | 0 | 1 | 1025 | 1 | 1025 | 0 | 1821 | 100 | BAC0212\|mdtC/yegO\|sp\|P76399\|MDTC_ECO |
| 20165_chromosome | mdtG/yceE | *Phytobacter diazotrophicus* | | BAPHDG_03366 | BAC0215\|mdtG/yceE\|sp\|P25744\|MDTG_EC | 82.921 | 404 | 69 | 0 | 2 | 405 | 5 | 408 | 0 | 659 | 99 | BAC0215\|mdtG/yceE\|sp\|P25744\|MDTG_ECO |
| 20165_chromosome | mdtK/ydhE | *Phytobacter diazotrophicus* | | BAPHDG_02840 | BAC0218\|mdtK/ydhE\|sp\|P37340\|MDTK_EC | 89.278 | 457 | 49 | 0 | 1 | 457 | 1 | 457 | 0 | 814 | 100 | BAC0218\|mdtK/ydhE\|sp\|P37340\|MDTK_ECO |
| 20165_chromosome | mgtA | *Phytobacter diazotrophicus* | | BAPHDG_00423 | BAC0087\|mgtA\|sp\|P0ABB8\|ATMA_ECOLI | 85.239 | 901 | 130 | 1 | 34 | 934 | 1 | 898 | 0 | 1600 | 96 | BAC0087\|mgtA\|sp\|P0ABB8\|ATMA_ECOLI |
| 20165_chromosome | mntH/yfeP | *Phytobacter diazotrophicus* | | BAPHDG_02646 | BAC0251\|mntH/yfeP\|sp\|P0A769\|MNTH_EC | 90.291 | 412 | 40 | 0 | 1 | 412 | 1 | 412 | 0 | 731 | 100 | BAC0251\|mntH/yfeP\|sp\|P0A769\|MNTH_ECO |
| 20165_chromosome | mntP/yebN | *Phytobacter diazotrophicus* | | BAPHDG_01558 | BAC0252\|mntP/yebN\|sp\|P76264\|MNTP_EC | 82.796 | 186 | 32 | 0 | 1 | 186 | 1 | 186 | 1.87e-113 | 316 | 99 | BAC0252\|mntP/yebN\|sp\|P76264\|MNTP_ECO |
| 20165_chromosome | mntR | *Phytobacter diazotrophicus* | | BAPHDG_00287 | BAC0253\|mntR\|sp\|P0A9F1\|MNTR_ECOLI | 89.542 | 153 | 15 | 1 | 1 | 152 | 1 | 153 | 6,73E-81 | 269 | 97 | BAC0253\|mntR\|sp\|P0A9F1\|MNTR_ECOLI |
| 20165_chromosome | modA | *Phytobacter diazotrophicus* | | BAPHDG_05277 | BAC0609\|modA\|sp\|P37329\|MODA_ECOLI | 83.137 | 255 | 43 | 0 | 1 | 255 | 1 | 255 | 3,37E-143 | 437 | 99 | BAC0609\|modA\|sp\|P37329\|MODA_ECOLI |
| 20165_chromosome | modB | *Phytobacter diazotrophicus* | | BAPHDG_05278 | BAC0610\|modB\|sp\|P0AF01\|MODB_ECOLI | 91.703 | 229 | 19 | 0 | 1 | 229 | 1 | 229 | 1.23e-140 | 388 | 100 | BAC0610\|modB\|sp\|P0AF01\|MODB_ECOLI |
| 20165_chromosome | modC | *Phytobacter diazotrophicus* | | BAPHDG_05279 | BAC0611\|modC\|sp\|P09833\|MODC_ECOLI | 85.511 | 352 | 51 | 0 | 1 | 352 | 1 | 352 | 0 | 582 | 100 | BAC0611\|modC\|sp\|P09833\|MODC_ECOLI |
| 20165_chromosome | modE | *Phytobacter diazotrophicus* | | BAPHDG_05274 | BAC0608\|modE\|sp\|P0A9G8\|MODE_ECOLI | 82.061 | 262 | 47 | 0 | 1 | 262 | 1 | 262 | 6,28E-126 | 392 | 100 | BAC0608\|modE\|sp\|P0A9G8\|MODE_ECOLI |
| 20165_chromosome | nfsA | *Phytobacter diazotrophicus* | | BAPHDG_00012 | BAC0540\|nfsA\|sp\|P17117\|NFSA_ECOLI | 82.083 | 240 | 43 | 0 | 11 | 250 | 1 | 240 | 5,94E-130 | 400 | 96 | BAC0540\|nfsA\|sp\|P17117\|NFSA_ECOLI |
| 20165_chromosome | nikA | *Phytobacter diazotrophicus* | | BAPHDG_00566 | BAC0270\|nikA\|sp\|P33590\|NIKA_ECOLI | 81.071 | 523 | 99 | 0 | 1 | 523 | 2 | 524 | 0 | 902 | 100 | BAC0270\|nikA\|sp\|P33590\|NIKA_ECOLI |
| 20165_chromosome | nikB | *Phytobacter diazotrophicus* | | BAPHDG_00567 | BAC0271\|nikB\|sp\|P33591\|NIKB_ECOLI | 83.758 | 314 | 51 | 0 | 1 | 314 | 1 | 314 | 0 | 546 | 100 | BAC0271\|nikB\|sp\|P33591\|NIKB_ECOLI |
| 20165_chromosome | nikC | *Phytobacter diazotrophicus* | | BAPHDG_00568 | BAC0272\|nikC\|sp\|P0AFA9\|NIKC_ECOLI | 84.477 | 277 | 43 | 0 | 1 | 277 | 1 | 277 | 5.59e-163 | 449 | 100 | BAC0272\|nikC\|sp\|P0AFA9\|NIKC_ECOLI |
| 20165_chromosome | nikR | *Phytobacter diazotrophicus* | | BAPHDG_00571 | BAC0275\|nikR\|sp\|P0A6Z6\|NIKR_ECOLI | 81.818 | 132 | 24 | 0 | 1 | 132 | 1 | 132 | 1.28e-67 | 196 | 89 | BAC0275\|nikR\|sp\|P0A6Z6\|NIKR_ECOLI |
| 20165_chromosome | oqxA | *Phytobacter diazotrophicus* | | BAPHDG_05209 | BAC0294\|oqxA\|tr\|Q69HW3\|Q69HW3_ECOL | 90.537 | 391 | 37 | 0 | 1 | 391 | 1 | 391 | 0 | 684 | 100 | BAC0294\|oqxA\|tr\|Q69HW3\|Q69HW3_ECOLX |
| 20165_chromosome | oqxB | *Phytobacter diazotrophicus* | | BAPHDG_05210 | BAC0295\|oqxB\|tr\|Q69HW2\|Q69HW2_ECOL | 96.952 | 1050 | 32 | 0 | 1 | 1050 | 1 | 1050 | 0 | 2056 | 100 | BAC0295\|oqxB\|tr\|Q69HW2\|Q69HW2_ECOLX |
| 20165_chromosome | ostA/lptD | *Phytobacter diazotrophicus* | | BAPHDG_04186 | BAC0296\|ostA/lptD\|sp\|P31554\|LPTD_ECOL | 81.656 | 785 | 139 | 4 | 9 | 789 | 1 | 784 | 0 | 1356 | 99 | BAC0296\|ostA/lptD\|sp\|P31554\|LPTD_ECOLI |
| 20165_chromosome | oxyRkp | *Phytobacter diazotrophicus* | | BAPHDG_03078 | BAC0536\|oxyRkp\|tr\|C4WZN6\|C4WZN6_KLE | 97.705 | 305 | 7 | 0 | 1 | 305 | 1 | 305 | 0 | 611 | 100 | BAC0536\|oxyRkp\|tr\|C4WZN6\|C4WZN6_KLEP |
| 20165_chromosome | pcoA | *Phytobacter diazotrophicus* | | BAPHDG_05333 | BAC0303\|pcoA\|sp\|Q47452\|PCOA_ECOLX | 100 | 605 | 0 | 0 | 1 | 605 | 1 | 605 | 0 | 1255 | 100 | BAC0303\|pcoA\|sp\|Q47452\|PCOA_ECOLX |
| 20165_chromosome | pcoB | *Phytobacter diazotrophicus* | | BAPHDG_05334 | BAC0304\|pcoB\|sp\|Q47453\|PCOB_ECOLX | 100 | 296 | 0 | 0 | 3 | 298 | 1 | 296 | 0 | 609 | 99 | BAC0304\|pcoB\|sp\|Q47453\|PCOB_ECOLX |
| 20165_chromosome | pcoC | *Phytobacter diazotrophicus* | | BAPHDG_05335 | BAC0305\|pcoC\|sp\|Q47454\|PCOC_ECOLX | 100 | 126 | 0 | 0 | 1 | 126 | 1 | 126 | 1,04E-75 | 256 | 100 | BAC0305\|pcoC\|sp\|Q47454\|PCOC_ECOLX |
| 20165_chromosome | pcoD | *Phytobacter diazotrophicus* | | BAPHDG_05336 | BAC0306\|pcoD\|sp\|Q47455\|PCOD_ECOLX | 99.676 | 309 | 1 | 0 | 1 | 309 | 1 | 309 | 0 | 611 | 100 | BAC0306\|pcoD\|sp\|Q47455\|PCOD_ECOLX |
| 20165_chromosome | pcoE | *Phytobacter diazotrophicus* | | BAPHDG_05339 | BAC0307\|pcoE\|sp\|Q47459\|PCOE_ECOLX | 90.972 | 144 | 13 | 0 | 1 | 144 | 1 | 144 | 1.94e-83 | 237 | 100 | BAC0307\|pcoE\|sp\|Q47459\|PCOE_ECOLX |
| 20165_chromosome | pcoR | *Phytobacter diazotrophicus* | | BAPHDG_05337 | BAC0308\|pcoR\|sp\|Q47456\|PCOR_ECOLX | 99.558 | 226 | 1 | 0 | 1 | 226 | 1 | 226 | 4.31e-167 | 455 | 100 | BAC0308\|pcoR\|sp\|Q47456\|PCOR_ECOLX |
| 20165_chromosome | pcoS | *Phytobacter diazotrophicus* | | BAPHDG_05338 | BAC0309\|pcoS\|sp\|Q47457\|PCOS_ECOLX | 98.712 | 466 | 6 | 0 | 1 | 466 | 1 | 466 | 0 | 945 | 100 | BAC0309\|pcoS\|sp\|Q47457\|PCOS_ECOLX |
| 20165_chromosome | phoB | *Phytobacter diazotrophicus* | | BAPHDG_03288 | BAC0530\|phoB\|tr\|C4X6T6\|C4X6T6_KLEPN | 90.991 | 222 | 20 | 0 | 1 | 222 | 15 | 236 | 3,26E-136 | 417 | 99 | BAC0530\|phoB\|tr\|C4X6T6\|C4X6T6_KLEPN |
| 20165_chromosome | phoR | *Phytobacter diazotrophicus* | | BAPHDG_03289 | BAC0531\|phoR\|tr\|C4X6T5\|C4X6T5_KLEPN | 81.59 | 478 | 87 | 1 | 1 | 477 | 5 | 482 | 0 | 827 | 99 | BAC0531\|phoR\|tr\|C4X6T5\|C4X6T5_KLEPN |
| 20165_chromosome | pitA | *Phytobacter diazotrophicus* | | BAPHDG_00609 | BAC0312\|pitA\|sp\|P0AFJ7\|PITA_ECOLI | 86.172 | 499 | 68 | 1 | 1 | 498 | 1 | 499 | 0 | 848 | 100 | BAC0312\|pitA\|sp\|P0AFJ7\|PITA_ECOLI |
| 20165_chromosome | pstA | *Phytobacter diazotrophicus* | | BAPHDG_03445 | BAC0315\|pstA\|sp\|P07654\|PSTA_ECOLI | 91.525 | 295 | 25 | 0 | 1 | 295 | 1 | 295 | 0 | 544 | 100 | BAC0315\|pstA\|sp\|P07654\|PSTA_ECOLI |
| 20165_chromosome | pstB | *Phytobacter diazotrophicus* | | BAPHDG_03446 | BAC0316\|pstB\|sp\|P0AAH0\|PSTB_ECOLI | 97.276 | 257 | 7 | 0 | 1 | 257 | 1 | 257 | 0 | 526 | 100 | BAC0316\|pstB\|sp\|P0AAH0\|PSTB_ECOLI |
| 20165_chromosome | pstC | *Phytobacter diazotrophicus* | | BAPHDG_03444 | BAC0317\|pstC\|sp\|P0AGH8\|PSTC_ECOLI | 94.984 | 319 | 16 | 0 | 1 | 319 | 1 | 319 | 0 | 594 | 100 | BAC0317\|pstC\|sp\|P0AGH8\|PSTC_ECOLI |
| 20165_chromosome | pstS | *Phytobacter diazotrophicus* | | BAPHDG_03443 | BAC0318\|pstS\|sp\|P0AG82\|PSTS_ECOLI | 87.861 | 346 | 42 | 0 | 1 | 346 | 1 | 346 | 0 | 602 | 100 | BAC0318\|pstS\|sp\|P0AG82\|PSTS_ECOLI |
| 20165_chromosome | rcnR/yohL | *Phytobacter diazotrophicus* | | BAPHDG_03963 | BAC0332\|rcnR/yohL\|sp\|P64530\|RCNR_EC | 87.778 | 90 | 11 | 0 | 1 | 90 | 1 | 90 | 2,23E-39 | 161 | 100 | BAC0332\|rcnR/yohL\|sp\|P64530\|RCNR_ECOL |

| | | | | | | | | | | | | | | | | | |
|---|---|---|---|---|---|---|---|---|---|---|---|---|---|---|---|---|---|
| 20165_chromosome | robA | *Phytobacter diazotrophicus* | | BAPHDG_04254 | BAC0334\|robA\|sp\|P0ACI0\|ROB_ECOLI | 81.661 | 289 | 53 | 0 | 1 | 289 | 1 | 289 | 0 | 496 | 100 | BAC0334\|robA\|sp\|P0ACI0\|ROB_ECOLI |
| 20165_chromosome | rpoS | *Phytobacter diazotrophicus* | | BAPHDG_04428 | BAC0335\|rpoS\|sp\|P35540\|RPOS_SHIFL | 98.788 | 330 | 4 | 0 | 1 | 330 | 1 | 330 | 0 | 652 | 100 | BAC0335\|rpoS\|sp\|P35540\|RPOS_SHIFL |
| 20165_chromosome | silA | *Phytobacter diazotrophicus* | | BAPHDG_05326 | BAC0341\|silA\|sp\|Q9ZHC9\|SILA_SALTM | 99.332 | 1048 | 7 | 0 | 1 | 1048 | 1 | 1048 | 0 | 2106 | 100 | BAC0341\|silA\|sp\|Q9ZHC9\|SILA_SALTM |
| 20165_chromosome | silB | *Phytobacter diazotrophicus* | | BAPHDG_05325 | BAC0342\|silB\|sp\|Q9ZHD0\|SILB_SALTM | 96.279 | 430 | 16 | 0 | 1 | 430 | 1 | 430 | 0 | 858 | 100 | BAC0342\|silB\|sp\|Q9ZHD0\|SILB_SALTM |
| 20165_chromosome | silC | *Phytobacter diazotrophicus* | | BAPHDG_05323 | BAC0343\|silC\|sp\|Q9ZHD2\|SILC_SALTM | 96.746 | 461 | 15 | 0 | 1 | 461 | 1 | 461 | 0 | 908 | 100 | BAC0343\|silC\|sp\|Q9ZHD2\|SILC_SALTM |
| 20165_chromosome | silE | *Phytobacter diazotrophicus* | | BAPHDG_05320 | BAC0344\|silE\|sp\|Q9Z4N3\|SILE_SALTM | 80.42 | 143 | 28 | 0 | 1 | 143 | 1 | 143 | 1.19e-84 | 239 | 100 | BAC0344\|silE\|sp\|Q9Z4N3\|SILE_SALTM |
| 20165_chromosome | silF | *Phytobacter diazotrophicus* | | BAPHDG_05324 | tr\|R4WBT7\|R4WBT7_KLEPN | 97.436 | 117 | 3 | 0 | 1 | 117 | 1 | 117 | 1.37e-82 | 232 | 100 | tr\|R4WBT7\|R4WBT7_KLEPN |
| 20165_chromosome | silP | *Phytobacter diazotrophicus* | | BAPHDG_05328 | BAC0346\|silP\|sp\|Q9ZHC7\|SILP_SALTM | 98.403 | 814 | 12 | 1 | 1 | 813 | 11 | 824 | 0 | 1629 | 100 | BAC0346\|silP\|sp\|Q9ZHC7\|SILP_SALTM |
| 20165_chromosome | silR | *Phytobacter diazotrophicus* | | BAPHDG_05322 | BAC0347\|silR\|sp\|Q9ZHD3\|SILR_SALTM | 92.982 | 228 | 14 | 2 | 1 | 226 | 1 | 228 | 1,07E-136 | 419 | 100 | BAC0347\|silR\|sp\|Q9ZHD3\|SILR_SALTM |
| 20165_chromosome | silS | *Phytobacter diazotrophicus* | | BAPHDG_05321 | BAC0348\|silS\|sp\|Q9ZHD4\|SILS_SALTM | 92.915 | 494 | 31 | 3 | 1 | 490 | 1 | 494 | 0 | 923 | 99 | BAC0348\|silS\|sp\|Q9ZHD4\|SILS_SALTM |
| 20165_chromosome | smdA | *Phytobacter diazotrophicus* | | BAPHDG_04924 | BAC0353\|smdA\|tr\|A7VN01\|A7VN01_SERMA | 81.261 | 587 | 110 | 0 | 1 | 587 | 1 | 587 | 0 | 951 | 100 | BAC0353\|smdA\|tr\|A7VN01\|A7VN01_SERMA |
| 20165_chromosome | sodA | *Phytobacter diazotrophicus* | | BAPHDG_04813 | BAC0368\|sodA\|sp\|P00448\|SODM_ECOLI | 97.087 | 206 | 6 | 0 | 1 | 206 | 1 | 206 | 1,32E-136 | 417 | 100 | BAC0368\|sodA\|sp\|P00448\|SODM_ECOLI |
| 20165_chromosome | sodB | *Phytobacter diazotrophicus* | | BAPHDG_02829 | BAC0707\|sodB\|sp\|P0AGD3\|SODF_ECOLI | 90.674 | 193 | 18 | 0 | 1 | 193 | 1 | 193 | 2,05E-117 | 367 | 100 | BAC0707\|sodB\|sp\|P0AGD3\|SODF_ECOLI |
| 20165_chromosome | soxR | *Phytobacter diazotrophicus* | | BAPHDG_03021 | BAC0370\|soxR\|sp\|P0ACS2\|SOXR_ECOLI | 88.816 | 152 | 17 | 0 | 1 | 152 | 1 | 152 | 7,89E-86 | 281 | 100 | BAC0370\|soxR\|sp\|P0ACS2\|SOXR_ECOLI |
| 20165_chromosome | soxS | *Phytobacter diazotrophicus* | | BAPHDG_03020 | BAC0371\|soxS\|sp\|P0A9E2\|SOXS_ECOLI | 90.476 | 105 | 10 | 0 | 1 | 105 | 1 | 105 | 3.8e-69 | 197 | 98 | BAC0371\|soxS\|sp\|P0A9E2\|SOXS_ECOLI |
| 20165_chromosome | sugE | *Phytobacter diazotrophicus* | | BAPHDG_00536 | BAC0378\|sugE\|sp\|P69937\|SUGE_ECOLI | 87.5 | 104 | 13 | 0 | 1 | 104 | 1 | 104 | 3.32e-59 | 172 | 99 | BAC0378\|sugE\|sp\|P69937\|SUGE_ECOLI |
| 20165_chromosome | tolC | *Phytobacter diazotrophicus* | | BAPHDG_01702 | BAC0393\|tolC\|sp\|P02930\|TOLC_ECOLI | 86.57 | 484 | 61 | 2 | 1 | 480 | 1 | 484 | 0 | 825 | 99 | BAC0393\|tolC\|sp\|P02930\|TOLC_ECOLI |
| 20165_chromosome | ychH | *Phytobacter diazotrophicus* | | BAPHDG_04875 | BAC0434\|ychH\|sp\|P0AB49\|YCHH_ECOLI | 86.957 | 92 | 11 | 1 | 1 | 91 | 1 | 92 | 1,89E-30 | 139 | 100 | BAC0434\|ychH\|sp\|P0AB49\|YCHH_ECOLI |
| 20165_chromosome | yieF | *Phytobacter diazotrophicus* | | BAPHDG_03453 | BAC0541\|yieF\|sp\|P0AGE6\|YIEF_ECOLI | 86.631 | 187 | 25 | 0 | 1 | 187 | 1 | 187 | 2.62e-122 | 338 | 99 | BAC0541\|yieF\|sp\|P0AGE6\|YIEF_ECOLI |
| 20165_chromosome | zntR/yhdM | *Phytobacter diazotrophicus* | | BAPHDG_05046 | BAC0462\|zntR/yhdM\|sp\|P0ACS5\|ZNTR_EC | 86.861 | 137 | 18 | 0 | 1 | 137 | 1 | 137 | 9.85e-90 | 252 | 99 | BAC0462\|zntR/yhdM\|sp\|P0ACS5\|ZNTR_ECO |
| 20165_chromosome | znuB/yebI | *Phytobacter diazotrophicus* | | BAPHDG_01512 | BAC0464\|znuB/yebI\|sp\|P39832\|ZNUB_ECO | 93.487 | 261 | 17 | 0 | 1 | 261 | 1 | 261 | 2,13E-159 | 479 | 100 | BAC0464\|znuB/yebI\|sp\|P39832\|ZNUB_ECOL |
| 20165_chromosome | znuC/yebM | *Phytobacter diazotrophicus* | | BAPHDG_01513 | BAC0465\|znuC/yebM\|sp\|P0A9X1\|ZNUC_EC | 88.4 | 250 | 29 | 0 | 1 | 250 | 1 | 250 | 5,21E-150 | 452 | 99 | BAC0465\|znuC/yebM\|sp\|P0A9X1\|ZNUC_ECO |
| 20165_chromosome | zraR/hydH | *Phytobacter diazotrophicus* | | BAPHDG_04964 | BAC0467\|zraR/hydH\|sp\|P14375\|ZRAR_ECO | 83.521 | 443 | 71 | 1 | 1 | 443 | 1 | 441 | 0 | 745 | 100 | BAC0467\|zraR/hydH\|sp\|P14375\|ZRAR_ECOL |
| 20165_chromosome | zupT/ygiE | *Phytobacter diazotrophicus* | | BAPHDG_01706 | BAC0469\|zupT/ygiE\|sp\|P0A8H3\|ZUPT_ECO | 88.803 | 259 | 27 | 1 | 1 | 259 | 1 | 257 | 9,00E-142 | 431 | 100 | BAC0469\|zupT/ygiE\|sp\|P0A8H3\|ZUPT_ECOL |
| 20165_chromosome | zur/yjbK | *Phytobacter diazotrophicus* | | BAPHDG_03000 | BAC0470\|zur/yjbK\|sp\|P0AC51\|ZUR_ECOLI | 88.304 | 171 | 20 | 0 | 1 | 171 | 1 | 171 | 2.17e-114 | 317 | 100 | BAC0470\|zur/yjbK\|sp\|P0AC51\|ZUR_ECOLI |
| 228_chromosome | acrA | *Phytobacter diazotrophicus* | Pd-PT4 | IKCKGI_04120 | BAC0005\|acrA\|sp\|P0AE06\|ACRA_ECOLI | 86.181 | 398 | 54 | 1 | 1 | 398 | 1 | 397 | 0 | 655 | 100 | BAC0005\|acrA\|sp\|P0AE06\|ACRA_ECOLI |
| 228_chromosome | acrB | *Phytobacter diazotrophicus* | Pd-PT4 | IKCKGI_04121 | BAC0006\|acrB\|sp\|P31224\|ACRB_ECOLI | 93.232 | 1049 | 71 | 0 | 1 | 1049 | 1 | 1049 | 0 | 1973 | 100 | BAC0006\|acrB\|sp\|P31224\|ACRB_ECOLI |
| 228_chromosome | acrD/yffA | *Phytobacter diazotrophicus* | Pd-PT4 | IKCKGI_01354 | BAC0008\|acrD/yffA\|sp\|P24177\|ACRD_ECOL | 91.418 | 1037 | 89 | 0 | 1 | 1037 | 1 | 1037 | 0 | 1967 | 100 | BAC0008\|acrD/yffA\|sp\|P24177\|ACRD_ECOLI |
| 228_chromosome | acrR/ybaH | *Phytobacter diazotrophicus* | Pd-PT4 | IKCKGI_04119 | BAC0011\|acrR/ybaH\|sp\|P0ACS9\|ACRR_EC | 81.308 | 214 | 40 | 0 | 1 | 214 | 1 | 214 | 1,40E-119 | 374 | 99 | BAC0011\|acrR/ybaH\|sp\|P0ACS9\|ACRR_ECO |
| 228_chromosome | actP/yjcG | *Phytobacter diazotrophicus* | Pd-PT4 | IKCKGI_04931 | BAC0564\|actP/yjcG\|sp\|P32705\|ACTP_ECOL | 95.446 | 549 | 25 | 0 | 1 | 549 | 1 | 549 | 0 | 1052 | 100 | BAC0564\|actP/yjcG\|sp\|P32705\|ACTP_ECOLI |
| 228_chromosome | arsC | *Phytobacter diazotrophicus* | Pd-PT4 | IKCKGI_02464 | sp\|P0AB96\|ARSC_ECOLI | 96.454 | 141 | 5 | 0 | 1 | 141 | 1 | 141 | 1,19E-83 | 277 | 100 | sp\|P0AB96\|ARSC_ECOLI |
| 228_chromosome | baeR | *Phytobacter diazotrophicus* | Pd-PT4 | IKCKGI_01684 | BAC0039\|baeR\|sp\|P69228\|BAER_ECOLI | 95.833 | 240 | 10 | 0 | 1 | 240 | 1 | 240 | 1,98E-155 | 467 | 100 | BAC0039\|baeR\|sp\|P69228\|BAER_ECOLI |
| 228_chromosome | baeS | *Phytobacter diazotrophicus* | Pd-PT4 | IKCKGI_01685 | BAC0040\|baeS\|sp\|P30847\|BAES_ECOLI | 80.527 | 493 | 70 | 1 | 1 | 493 | 1 | 467 | 0 | 766 | 100 | BAC0040\|baeS\|sp\|P30847\|BAES_ECOLI |
| 228_chromosome | bcr | *Phytobacter diazotrophicus* | Pd-PT4 | IKCKGI_01581 | BAC0041\|bcr\|sp\|P28246\|BCR_ECOLI | 90.909 | 396 | 36 | 0 | 1 | 396 | 1 | 396 | 0 | 696 | 99 | BAC0041\|bcr\|sp\|P28246\|BCR_ECOLI |
| 228_chromosome | bhsA/ycfR/com | *Phytobacter diazotrophicus* | Pd-PT4 | IKCKGI_02042 | BAC0049\|bhsA/ycfR/comC\|sp\|P0AB40\|BHSA | 80 | 85 | 17 | 0 | 1 | 85 | 1 | 85 | 3,83E-31 | 140 | 100 | BAC0049\|bhsA/ycfR/comC\|sp\|P0AB40\|BHSA_ |
| 228_chromosome | copA | *Phytobacter diazotrophicus* | Pd-PT4 | IKCKGI_04099 | BAC0725\|copA\|sp\|Q59385\|COPA_ECOLI | 86.691 | 834 | 110 | 1 | 1 | 833 | 1 | 834 | 0 | 1418 | 100 | BAC0725\|copA\|sp\|Q59385\|COPA_ECOLI |
| 228_chromosome | corA | *Phytobacter diazotrophicus* | Pd-PT4 | IKCKGI_05116 | BAC0086\|corA\|sp\|P0ABI4\|CORA_ECOLI | 96.519 | 316 | 11 | 0 | 1 | 316 | 1 | 316 | 0 | 623 | 100 | BAC0086\|corA\|sp\|P0ABI4\|CORA_ECOLI |
| 228_chromosome | corC | *Phytobacter diazotrophicus* | Pd-PT4 | IKCKGI_03833 | BAC0088\|corC\|sp\|P0A2L3\|CORC_SALTY | 96.918 | 292 | 9 | 0 | 1 | 292 | 1 | 292 | 0 | 574 | 100 | BAC0088\|corC\|sp\|P0A2L3\|CORC_SALTY |
| 228_chromosome | corD | *Phytobacter diazotrophicus* | Pd-PT4 | IKCKGI_04538 | BAC0644\|corD\|sp\|Q56017\|APAG_SALTY | 88.8 | 125 | 14 | 0 | 1 | 125 | 1 | 125 | 8.51e-80 | 226 | 100 | BAC0644\|corD\|sp\|Q56017\|APAG_SALTY |
| 228_chromosome | cpxA | *Phytobacter diazotrophicus* | Pd-PT4 | IKCKGI_05241 | BAC0532\|cpxA\|tr\|C4WZK5\|C4WZK5_KLEPN | 93.86 | 456 | 28 | 0 | 1 | 456 | 1 | 456 | 0 | 815 | 99 | BAC0532\|cpxA\|tr\|C4WZK5\|C4WZK5_KLEPN |
| 228_chromosome | cpxR | *Phytobacter diazotrophicus* | Pd-PT4 | IKCKGI_05240 | BAC0533\|cpxR\|tr\|C4WZK6\|C4WZK6_KLEPN | 94.828 | 232 | 12 | 0 | 1 | 232 | 1 | 232 | 7,17E-138 | 419 | 100 | BAC0533\|cpxR\|tr\|C4WZK6\|C4WZK6_KLEPN |
| 228_chromosome | cueR/ybbI | *Phytobacter diazotrophicus* | Pd-PT4 | IKCKGI_04098 | BAC0105\|cueR/ybbI\|sp\|P0A9G4\|CUER_ECO | 87.313 | 134 | 17 | 0 | 1 | 134 | 1 | 134 | 5.2e-89 | 250 | 97 | BAC0105\|cueR/ybbI\|sp\|P0A9G4\|CUER_ECO |
| 228_chromosome | cutA | *Phytobacter diazotrophicus* | Pd-PT4 | IKCKGI_04893 | BAC0113\|cutA\|sp\|P69488\|CUTA_ECOLI | 82.353 | 102 | 18 | 0 | 6 | 107 | 11 | 112 | 2.73e-62 | 181 | 95 | BAC0113\|cutA\|sp\|P69488\|CUTA_ECOLI |
| 228_chromosome | cutE/lnt | *Phytobacter diazotrophicus* | Pd-PT4 | IKCKGI_03834 | BAC0115\|cutE/lnt\|sp\|P23930\|LNT_ECOLI | 83.594 | 512 | 84 | 0 | 1 | 512 | 1 | 512 | 0 | 884 | 100 | BAC0115\|cutE/lnt\|sp\|P23930\|LNT_ECOLI |
| 228_chromosome | dsbA | *Phytobacter diazotrophicus* | Pd-PT4 | IKCKGI_05314 | BAC0136\|dsbA\|sp\|P0AEG4\|DSBA_ECOLI | 84.615 | 208 | 31 | 1 | 1 | 207 | 1 | 208 | 8.24e-136 | 374 | 100 | BAC0136\|dsbA\|sp\|P0AEG4\|DSBA_ECOLI |
| 228_chromosome | dsbB | *Phytobacter diazotrophicus* | Pd-PT4 | IKCKGI_03255 | BAC0137\|dsbB\|sp\|P0A6M2\|DSBB_ECOLI | 82.955 | 176 | 30 | 0 | 1 | 176 | 1 | 176 | 1.18e-112 | 313 | 100 | BAC0137\|dsbB\|sp\|P0A6M2\|DSBB_ECOLI |
| 228_chromosome | dsbC | *Phytobacter diazotrophicus* | Pd-PT4 | IKCKGI_00893 | BAC0138\|dsbC\|sp\|P0AEG6\|DSBC_ECOLI | 85.654 | 237 | 33 | 1 | 1 | 237 | 1 | 236 | 3,94E-140 | 428 | 100 | BAC0138\|dsbC\|sp\|P0AEG6\|DSBC_ECOLI |
| 228_chromosome | emmdR | *Phytobacter diazotrophicus* | Pd-PT4 | IKCKGI_01869 | BAC0146\|emmdR\|tr\|D5CJ69\|D5CJ69_ENTC | 89.542 | 459 | 48 | 0 | 1 | 459 | 1 | 459 | 0 | 826 | 99 | BAC0146\|emmdR\|tr\|D5CJ69\|D5CJ69_ENTCC |
| 228_chromosome | emrA | *Phytobacter diazotrophicus* | Pd-PT4 | IKCKGI_01137 | BAC0147\|emrA\|sp\|P27303\|EMRA_ECOLI | 85.385 | 390 | 57 | 0 | 1 | 390 | 1 | 390 | 0 | 672 | 100 | BAC0147\|emrA\|sp\|P27303\|EMRA_ECOLI |
| 228_chromosome | emrB | *Phytobacter diazotrophicus* | Pd-PT4 | IKCKGI_01136 | BAC0148\|emrB\|sp\|P0AEJ0\|EMRB_ECOLI | 96.875 | 512 | 16 | 0 | 1 | 512 | 1 | 512 | 0 | 1006 | 100 | BAC0148\|emrB\|sp\|P0AEJ0\|EMRB_ECOLI |
| 228_chromosome | emrD | *Phytobacter diazotrophicus* | Pd-PT4 | IKCKGI_00026 | BAC0149\|emrD\|sp\|P31442\|EMRD_ECOLI | 83.59 | 390 | 64 | 0 | 1 | 390 | 1 | 390 | 0 | 576 | 94 | BAC0149\|emrD\|sp\|P31442\|EMRD_ECOLI |
| 228_chromosome | emrR | *Phytobacter diazotrophicus* | Pd-PT4 | IKCKGI_01138 | BAC0559\|emrR\|sp\|P0ACR9\|MPRA_ECOLI | 94.286 | 175 | 10 | 0 | 1 | 175 | 1 | 175 | 2.37e-125 | 345 | 99 | BAC0559\|emrR\|sp\|P0ACR9\|MPRA_ECOLI |
| 228_chromosome | fabI | *Phytobacter diazotrophicus* | Pd-PT4 | IKCKGI_02874 | BAC0156\|fabI\|sp\|P0AEK4\|FABI_ECOLI | 98.473 | 262 | 4 | 0 | 1 | 262 | 1 | 262 | 0 | 531 | 100 | BAC0156\|fabI\|sp\|P0AEK4\|FABI_ECOLI |
| 228_chromosome | fieF/yiip | *Phytobacter diazotrophicus* | Pd-PT4 | IKCKGI_05238 | BAC0167\|fieF/yiip\|sp\|P69380\|FIEF_ECOLI | 92.123 | 292 | 23 | 0 | 1 | 292 | 1 | 292 | 0 | 536 | 99 | BAC0167\|fieF/yiip\|sp\|P69380\|FIEF_ECOLI |
| 228_chromosome | glpF | *Phytobacter diazotrophicus* | Pd-PT4 | IKCKGI_05225 | BAC0181\|glpF\|sp\|P0AER0\|GLPF_ECOLI | 93.262 | 282 | 18 | 1 | 1 | 282 | 1 | 281 | 0 | 531 | 100 | BAC0181\|glpF\|sp\|P0AER0\|GLPF_ECOLI |
| 228_chromosome | ibpA | *Phytobacter diazotrophicus* | Pd-PT4 | IKCKGI_00018 | BAC0194\|ibpA\|sp\|P0C054\|IBPA_ECOLI | 94.891 | 137 | 7 | 0 | 1 | 137 | 1 | 137 | 6.43e-95 | 265 | 100 | BAC0194\|ibpA\|sp\|P0C054\|IBPA_ECOLI |
| 228_chromosome | ibpB | *Phytobacter diazotrophicus* | Pd-PT4 | IKCKGI_00019 | BAC0195\|ibpB\|sp\|P0C058\|IBPB_ECOLI | 82.394 | 142 | 25 | 0 | 1 | 142 | 1 | 142 | 3,26E-71 | 246 | 100 | BAC0195\|ibpB\|sp\|P0C058\|IBPB_ECOLI |
| 228_chromosome | iclR | *Phytobacter diazotrophicus* | Pd-PT4 | IKCKGI_05001 | BAC0196\|iclR\|sp\|P16528\|ICLR_ECOLI | 90.146 | 274 | 27 | 0 | 1 | 274 | 1 | 274 | 0 | 513 | 99 | BAC0196\|iclR\|sp\|P16528\|ICLR_ECOLI |
| 228_chromosome | kexD | *Phytobacter diazotrophicus* | Pd-PT4 | IKCKGI_02382 | BAC0492\|kexD\|tr\|A6TA71\|A6TA71_KLEP7 | 86.21 | 1037 | 143 | 0 | 1 | 1037 | 1 | 1037 | 0 | 1838 | 99 | BAC0492\|kexD\|tr\|A6TA71\|A6TA71_KLEP7 |
| 228_chromosome | kpnE | *Phytobacter diazotrophicus* | Pd-PT4 | IKCKGI_02485 | BAC0476\|kpnE\|tr\|C4X7Z3\|C4X7Z3_KLEPN | 81.667 | 120 | 22 | 0 | 1 | 120 | 1 | 120 | 1.63e-65 | 189 | 100 | BAC0476\|kpnE\|tr\|C4X7Z3\|C4X7Z3_KLEPN |
| 228_chromosome | kpnF | *Phytobacter diazotrophicus* | Pd-PT4 | IKCKGI_02486 | BAC0477\|kpnF\|tr\|C4X7Z4\|C4X7Z4_KLEPN | 83.486 | 109 | 18 | 0 | 1 | 109 | 1 | 109 | 6.4e-63 | 182 | 100 | BAC0477\|kpnF\|tr\|C4X7Z4\|C4X7Z4_KLEPN |
| 228_chromosome | kpnO | *Phytobacter diazotrophicus* | Pd-PT4 | IKCKGI_01562 | BAC0529\|kpnO\|tr\|C4XBC3\|C4XBC3_KLEPN | 82.933 | 375 | 52 | 3 | 1 | 373 | 1 | 365 | 0 | 608 | 100 | BAC0529\|kpnO\|tr\|C4XBC3\|C4XBC3_KLEPN |
| 228_chromosome | marA | *Phytobacter diazotrophicus* | Pd-PT4 | IKCKGI_02568 | BAC0560\|marA\|sp\|P0ACH5\|MARA_ECOLI | 92.913 | 127 | 9 | 0 | 1 | 127 | 1 | 127 | 8.32e-88 | 246 | 100 | BAC0560\|marA\|sp\|P0ACH5\|MARA_ECOLI |
| 228_chromosome | marR | *Phytobacter diazotrophicus* | Pd-PT4 | IKCKGI_02569 | BAC0561\|marR\|sp\|P27245\|MARR_ECOLI | 93.056 | 144 | 10 | 0 | 1 | 144 | 1 | 144 | 3,60E-83 | 276 | 100 | BAC0561\|marR\|sp\|P27245\|MARR_ECOLI |
| 228_chromosome | mdfA/cmr | *Phytobacter diazotrophicus* | Pd-PT4 | IKCKGI_03611 | BAC0208\|mdfA/cmr\|sp\|P0AEY8\|MDFA_ECO | 86.797 | 409 | 54 | 0 | 1 | 409 | 1 | 409 | 0 | 714 | 99 | BAC0208\|mdfA/cmr\|sp\|P0AEY8\|MDFA_ECOL |
| 228_chromosome | mdtA/yegM | *Phytobacter diazotrophicus* | Pd-PT4 | IKCKGI_01689 | BAC0210\|mdtA/yegM\|sp\|P76397\|MDTA_EC | 81.535 | 417 | 71 | 3 | 1 | 413 | 1 | 415 | 0 | 642 | 100 | BAC0210\|mdtA/yegM\|sp\|P76397\|MDTA_ECO |
| 228_chromosome | mdtB/yegN | *Phytobacter diazotrophicus* | Pd-PT4 | IKCKGI_01688 | BAC0211\|mdtB/yegN\|sp\|P76398\|MDTB_EC | 92.788 | 1040 | 75 | 0 | 1 | 1040 | 1 | 1040 | 0 | 1874 | 100 | BAC0211\|mdtB/yegN\|sp\|P76398\|MDTB_ECO |
| 228_chromosome | mdtC/yegO | *Phytobacter diazotrophicus* | Pd-PT4 | IKCKGI_01687 | BAC0212\|mdtC/yegO\|sp\|P76399\|MDTC_EC | 92.293 | 1025 | 78 | 1 | 1 | 1024 | 1 | 1025 | 0 | 1864 | 100 | BAC0212\|mdtC/yegO\|sp\|P76399\|MDTC_ECO |
| 228_chromosome | mdtG/yceE | *Phytobacter diazotrophicus* | Pd-PT4 | IKCKGI_01980 | BAC0215\|mdtG/yceE\|sp\|P25744\|MDTG_EC | 82.921 | 404 | 69 | 0 | 2 | 405 | 5 | 408 | 0 | 659 | 98 | BAC0215\|mdtG/yceE\|sp\|P25744\|MDTG_ECO |
| 228_chromosome | mdtK/ydhE | *Phytobacter diazotrophicus* | Pd-PT4 | IKCKGI_02280 | BAC0218\|mdtK/ydhE\|sp\|P37340\|MDTK_EC | 90.372 | 457 | 44 | 0 | 1 | 457 | 1 | 457 | 0 | 820 | 100 | BAC0218\|mdtK/ydhE\|sp\|P37340\|MDTK_ECO |
| 228_chromosome | mgtA | *Phytobacter diazotrophicus* | Pd-PT4 | IKCKGI_04760 | BAC0087\|mgtA\|sp\|P0ABB8\|ATMA_ECOLI | 86.792 | 901 | 116 | 1 | 1 | 901 | 1 | 898 | 0 | 1620 | 100 | BAC0087\|mgtA\|sp\|P0ABB8\|ATMA_ECOLI |
| 228_chromosome | mntH/yfeP | *Phytobacter diazotrophicus* | Pd-PT4 | IKCKGI_01396 | BAC0251\|mntH/yfeP\|sp\|P0A769\|MNTH_EC | 91.505 | 412 | 35 | 0 | 1 | 412 | 1 | 412 | 0 | 740 | 100 | BAC0251\|mntH/yfeP\|sp\|P0A769\|MNTH_ECO |
| 228_chromosome | mntP/yebN | *Phytobacter diazotrophicus* | Pd-PT4 | IKCKGI_03280 | BAC0252\|mntP/yebN\|sp\|P76264\|MNTP_EC | 82.796 | 186 | 32 | 0 | 1 | 186 | 1 | 186 | 2.72e-113 | 316 | 99 | BAC0252\|mntP/yebN\|sp\|P76264\|MNTP_ECO |
| 228_chromosome | mntR | *Phytobacter diazotrophicus* | Pd-PT4 | IKCKGI_03660 | BAC0253\|mntR\|sp\|P0A9F1\|MNTR_ECOLI | 92.157 | 153 | 11 | 1 | 1 | 152 | 1 | 153 | 1,70E-83 | 278 | 97 | BAC0253\|mntR\|sp\|P0A9F1\|MNTR_ECOLI |
| 228_chromosome | modA | *Phytobacter diazotrophicus* | Pd-PT4 | IKCKGI_03746 | BAC0609\|modA\|sp\|P37329\|MODA_ECOLI | 83.658 | 257 | 42 | 0 | 1 | 257 | 1 | 257 | 2,63E-145 | 443 | 100 | BAC0609\|modA\|sp\|P37329\|MODA_ECOLI |
| 228_chromosome | modB | *Phytobacter diazotrophicus* | Pd-PT4 | IKCKGI_03745 | BAC0610\|modB\|sp\|P0AF01\|MODB_ECOLI | 92.683 | 205 | 15 | 0 | 19 | 223 | 25 | 229 | 8,69E-110 | 348 | 92 | BAC0610\|modB\|sp\|P0AF01\|MODB_ECOLI |
| 228_chromosome | modC | *Phytobacter diazotrophicus* | Pd-PT4 | IKCKGI_03744 | BAC0611\|modC\|sp\|P09833\|MODC_ECOLI | 87.784 | 352 | 43 | 0 | 1 | 352 | 1 | 352 | 0 | 597 | 100 | BAC0611\|modC\|sp\|P09833\|MODC_ECOLI |
| 228_chromosome | modE | *Phytobacter diazotrophicus* | Pd-PT4 | IKCKGI_03749 | BAC0608\|modE\|sp\|P0A9G8\|MODE_ECOLI | 82.061 | 262 | 47 | 0 | 1 | 262 | 1 | 262 | 1.26e-141 | 394 | 100 | BAC0608\|modE\|sp\|P0A9G8\|MODE_ECOLI |
| 228_chromosome | nfsA | *Phytobacter diazotrophicus* | Pd-PT4 | IKCKGI_03596 | BAC0540\|nfsA\|sp\|P17117\|NFSA_ECOLI | 81.25 | 240 | 45 | 0 | 1 | 240 | 1 | 240 | 1,02E-127 | 397 | 100 | BAC0540\|nfsA\|sp\|P17117\|NFSA_ECOLI |
| 228_chromosome | nikA | *Phytobacter diazotrophicus* | Pd-PT4 | IKCKGI_00317 | BAC0270\|nikA\|sp\|P33590\|NIKA_ECOLI | 82.792 | 523 | 90 | 0 | 1 | 523 | 2 | 524 | 0 | 913 | 100 | BAC0270\|nikA\|sp\|P33590\|NIKA_ECOLI |
| 228_chromosome | nikB | *Phytobacter diazotrophicus* | Pd-PT4 | IKCKGI_00316 | BAC0271\|nikB\|sp\|P33591\|NIKB_ECOLI | 91.72 | 314 | 26 | 0 | 1 | 314 | 1 | 314 | 0 | 583 | 100 | BAC0271\|nikB\|sp\|P33591\|NIKB_ECOLI |
| 228_chromosome | nikC | *Phytobacter diazotrophicus* | Pd-PT4 | IKCKGI_00315 | BAC0272\|nikC\|sp\|P0AFA9\|NIKC_ECOLI | 86.643 | 277 | 37 | 0 | 1 | 277 | 1 | 277 | 1,52E-149 | 455 | 100 | BAC0272\|nikC\|sp\|P0AFA9\|NIKC_ECOLI |
| 228_chromosome | nikR | *Phytobacter diazotrophicus* | Pd-PT4 | IKCKGI_00312 | BAC0275\|nikR\|sp\|P0A6Z6\|NIKR_ECOLI | 82.576 | 132 | 23 | 0 | 1 | 132 | 1 | 132 | 1.74e-68 | 199 | 89 | BAC0275\|nikR\|sp\|P0A6Z6\|NIKR_ECOLI |
| 228_chromosome | ostA/lptD | *Phytobacter diazotrophicus* | Pd-PT4 | IKCKGI_04534 | BAC0296\|ostA/lptD\|sp\|P31554\|LPTD_ECOL | 83.439 | 785 | 125 | 4 | 1 | 781 | 1 | 784 | 0 | 1376 | 100 | BAC0296\|ostA/lptD\|sp\|P31554\|LPTD_ECOLI |
| 228_chromosome | oxyRkp | *Phytobacter diazotrophicus* | Pd-PT4 | IKCKGI_05184 | BAC0536\|oxyRkp\|tr\|C4WZN6\|C4WZN6_KLE | 96.393 | 305 | 11 | 0 | 1 | 305 | 1 | 305 | 0 | 605 | 100 | BAC0536\|oxyRkp\|tr\|C4WZN6\|C4WZN6_KLEP |
| 228_chromosome | phoB | *Phytobacter diazotrophicus* | Pd-PT4 | IKCKGI_02062 | BAC0530\|phoB\|tr\|C4X6T6\|C4X6T6_KLEPN | 89.189 | 222 | 24 | 0 | 1 | 222 | 15 | 236 | 5.83e-149 | 409 | 99 | BAC0530\|phoB\|tr\|C4X6T6\|C4X6T6_KLEPN |
| 228_chromosome | phoR | *Phytobacter diazotrophicus* | Pd-PT4 | IKCKGI_02061 | BAC0531\|phoR\|tr\|C4X6T5\|C4X6T5_KLEPN | 81.59 | 478 | 87 | 1 | 1 | 477 | 5 | 482 | 0 | 827 | 99 | BAC0531\|phoR\|tr\|C4X6T5\|C4X6T5_KLEPN |
| 228_chromosome | pitA | *Phytobacter diazotrophicus* | Pd-PT4 | IKCKGI_00274 | BAC0312\|pitA\|sp\|P0AFJ7\|PITA_ECOLI | 89.178 | 499 | 53 | 1 | 1 | 498 | 1 | 499 | 0 | 867 | 100 | BAC0312\|pitA\|sp\|P0AFJ7\|PITA_ECOLI |
| 228_chromosome | pstA | *Phytobacter diazotrophicus* | Pd-PT4 | IKCKGI_05355 | BAC0315\|pstA\|sp\|P07654\|PSTA_ECOLI | 94.915 | 295 | 15 | 0 | 1 | 295 | 1 | 295 | 0 | 558 | 100 | BAC0315\|pstA\|sp\|P07654\|PSTA_ECOLI |
| 228_chromosome | pstB | *Phytobacter diazotrophicus* | Pd-PT4 | IKCKGI_05356 | BAC0316\|pstB\|sp\|P0AAH0\|PSTB_ECOLI | 100 | 257 | 0 | 0 | 1 | 257 | 1 | 257 | 0 | 539 | 100 | BAC0316\|pstB\|sp\|P0AAH0\|PSTB_ECOLI |
| 228_chromosome | pstC | *Phytobacter diazotrophicus* | Pd-PT4 | IKCKGI_05354 | BAC0317\|pstC\|sp\|P0AGH8\|PSTC_ECOLI | 98.746 | 319 | 4 | 0 | 1 | 319 | 1 | 319 | 0 | 614 | 100 | BAC0317\|pstC\|sp\|P0AGH8\|PSTC_ECOLI |

| | | | | | | | | | | | | | | | | | | |
|---|---|---|---|---|---|---|---|---|---|---|---|---|---|---|---|---|---|---|
| 228_chromosome | pstS | *Phytobacter diazotrophicus* | Pd-PT4 | | IKCKGI_05353 | BAC0318\|pstS\|sp\|P0AG82\|PSTS_ECOLI | 96.243 | 346 | 13 | 0 | 1 | 346 | 1 | 346 | 0 | 652 | 100 | BAC0318\|pstS\|sp\|P0AG82\|PSTS_ECOLI |
| 228_chromosome | rcnR/yohL | *Phytobacter diazotrophicus* | Pd-PT4 | | IKCKGI_01274 | BAC0332\|rcnR/yohL\|sp\|P64530\|RCNR_ECO | 87.778 | 90 | 11 | 0 | 1 | 90 | 1 | 90 | 2,23E-39 | 161 | 100 | BAC0332\|rcnR/yohL\|sp\|P64530\|RCNR_ECOL |
| 228_chromosome | robA | *Phytobacter diazotrophicus* | Pd-PT4 | | IKCKGI_04604 | BAC0334\|robA\|sp\|P0ACI0\|ROB_ECOLI | 82.699 | 289 | 50 | 0 | 1 | 289 | 1 | 289 | 0 | 502 | 100 | BAC0334\|robA\|sp\|P0ACI0\|ROB_ECOLI |
| 228_chromosome | rpoS | *Phytobacter diazotrophicus* | Pd-PT4 | | IKCKGI_01054 | BAC0335\|rpoS\|sp\|P35540\|RPOS_SHIFL | 99.697 | 330 | 1 | 0 | 1 | 330 | 1 | 330 | 0 | 657 | 100 | BAC0335\|rpoS\|sp\|P35540\|RPOS_SHIFL |
| 228_chromosome | smdA | *Phytobacter diazotrophicus* | Pd-PT4 | | IKCKGI_04153 | BAC0353\|smdA\|tr\|A7VN01\|A7VN01_SERMA | 80.409 | 587 | 115 | 0 | 1 | 587 | 1 | 587 | 0 | 948 | 100 | BAC0353\|smdA\|tr\|A7VN01\|A7VN01_SERMA |
| 228_chromosome | sodA | *Phytobacter diazotrophicus* | Pd-PT4 | | IKCKGI_05245 | BAC0368\|sodA\|sp\|P00448\|SODM_ECOLI | 99.515 | 206 | 1 | 0 | 1 | 206 | 1 | 206 | 4.83e-156 | 425 | 100 | BAC0368\|sodA\|sp\|P00448\|SODM_ECOLI |
| 228_chromosome | sodB | *Phytobacter diazotrophicus* | Pd-PT4 | | IKCKGI_02291 | BAC0707\|sodB\|sp\|P0AGD3\|SODF_ECOLI | 95.337 | 193 | 9 | 0 | 1 | 193 | 1 | 193 | 2.36e-139 | 382 | 100 | BAC0707\|sodB\|sp\|P0AGD3\|SODF_ECOLI |
| 228_chromosome | soxR | *Phytobacter diazotrophicus* | Pd-PT4 | | IKCKGI_04941 | BAC0370\|soxR\|sp\|P0ACS2\|SOXR_ECOLI | 90.789 | 152 | 14 | 0 | 1 | 152 | 1 | 152 | 2.49e-102 | 285 | 100 | BAC0370\|soxR\|sp\|P0ACS2\|SOXR_ECOLI |
| 228_chromosome | soxS | *Phytobacter diazotrophicus* | Pd-PT4 | | IKCKGI_04942 | BAC0371\|soxS\|sp\|P0A9E2\|SOXS_ECOLI | 92.453 | 106 | 8 | 0 | 1 | 106 | 1 | 106 | 3.5e-71 | 202 | 99 | BAC0371\|soxS\|sp\|P0A9E2\|SOXS_ECOLI |
| 228_chromosome | sugE | *Phytobacter diazotrophicus* | Pd-PT4 | | IKCKGI_04877 | BAC0378\|sugE\|sp\|P69937\|SUGE_ECOLI | 87.5 | 104 | 13 | 0 | 1 | 104 | 1 | 104 | 3.32e-59 | 172 | 99 | BAC0378\|sugE\|sp\|P69937\|SUGE_ECOLI |
| 228_chromosome | tehB | *Phytobacter diazotrophicus* | Pd-PT4 | | IKCKGI_02801 | BAC0385\|tehB\|sp\|P25397\|TEHB_ECOLI | 80.612 | 196 | 38 | 0 | 1 | 196 | 1 | 196 | 4.15e-120 | 333 | 99 | BAC0385\|tehB\|sp\|P25397\|TEHB_ECOLI |
| 228_chromosome | tolC | *Phytobacter diazotrophicus* | Pd-PT4 | | IKCKGI_00747 | BAC0393\|tolC\|sp\|P02930\|TOLC_ECOLI | 88.43 | 484 | 52 | 2 | 1 | 480 | 1 | 484 | 0 | 833 | 99 | BAC0393\|tolC\|sp\|P02930\|TOLC_ECOLI |
| 228_chromosome | ychH | *Phytobacter diazotrophicus* | Pd-PT4 | | IKCKGI_02973 | BAC0434\|ychH\|sp\|P0AB49\|YCHH_ECOLI | 86.957 | 92 | 11 | 1 | 1 | 91 | 1 | 92 | 1,89E-30 | 139 | 100 | BAC0434\|ychH\|sp\|P0AB49\|YCHH_ECOLI |
| 228_chromosome | yieF | *Phytobacter diazotrophicus* | Pd-PT4 | | IKCKGI_05362 | BAC0541\|yieF\|sp\|P0AGE6\|YIEF_ECOLI | 89.305 | 187 | 20 | 0 | 1 | 187 | 1 | 187 | 5.44e-126 | 348 | 99 | BAC0541\|yieF\|sp\|P0AGE6\|YIEF_ECOLI |
| 228_chromosome | yodD | *Phytobacter diazotrophicus* | Pd-PT4 | | IKCKGI_01906 | BAC0451\|yodD\|sp\|P64519\|YODD_ECOLI | 82.895 | 76 | 12 | 1 | 1 | 76 | 1 | 75 | 1.97e-41 | 125 | 100 | BAC0451\|yodD\|sp\|P64519\|YODD_ECOLI |
| 228_chromosome | zntR/yhdM | *Phytobacter diazotrophicus* | Pd-PT4 | | IKCKGI_00487 | BAC0462\|zntR/yhdM\|sp\|P0ACS5\|ZNTR_ECO | 86.861 | 137 | 18 | 0 | 1 | 137 | 1 | 137 | 9.85e-90 | 252 | 99 | BAC0462\|zntR/yhdM\|sp\|P0ACS5\|ZNTR_ECO |
| 228_chromosome | znuA/yebL | *Phytobacter diazotrophicus* | Pd-PT4 | | IKCKGI_03323 | BAC0463\|znuA/yebL\|sp\|P39172\|ZNUA_ECO | 81.529 | 314 | 54 | 1 | 6 | 319 | 1 | 310 | 0 | 501 | 98 | BAC0463\|znuA/yebL\|sp\|P39172\|ZNUA_ECOL |
| 228_chromosome | znuB/yebI | *Phytobacter diazotrophicus* | Pd-PT4 | | IKCKGI_03325 | BAC0464\|znuB/yebI\|sp\|P39832\|ZNUB_ECOL | 93.87 | 261 | 16 | 0 | 1 | 261 | 1 | 261 | 3,38E-160 | 481 | 100 | BAC0464\|znuB/yebI\|sp\|P39832\|ZNUB_ECOLI |
| 228_chromosome | znuC/yebM | *Phytobacter diazotrophicus* | Pd-PT4 | | IKCKGI_03324 | BAC0465\|znuC/yebM\|sp\|P0A9X1\|ZNUC_EC | 88.8 | 250 | 28 | 0 | 1 | 250 | 1 | 250 | 4,62E-150 | 454 | 99 | BAC0465\|znuC/yebM\|sp\|P0A9X1\|ZNUC_ECO |
| 228_chromosome | zraR/hydH | *Phytobacter diazotrophicus* | Pd-PT4 | | IKCKGI_05016 | BAC0467\|zraR/hydH\|sp\|P14375\|ZRAR_ECO | 86.456 | 443 | 58 | 1 | 1 | 443 | 1 | 441 | 0 | 765 | 100 | BAC0467\|zraR/hydH\|sp\|P14375\|ZRAR_ECOL |
| 228_chromosome | zupT/ygiE | *Phytobacter diazotrophicus* | Pd-PT4 | | IKCKGI_00743 | BAC0469\|zupT/ygiE\|sp\|P0A8H3\|ZUPT_ECO | 88.803 | 259 | 27 | 1 | 1 | 259 | 1 | 257 | 9,00E-142 | 431 | 100 | BAC0469\|zupT/ygiE\|sp\|P0A8H3\|ZUPT_ECOL |
| 228_chromosome | zur/yjbK | *Phytobacter diazotrophicus* | Pd-PT4 | | IKCKGI_04962 | BAC0470\|zur/yjbK\|sp\|P0AC51\|ZUR_ECOLI | 90.058 | 171 | 17 | 0 | 1 | 171 | 1 | 171 | 1.85e-117 | 325 | 100 | BAC0470\|zur/yjbK\|sp\|P0AC51\|ZUR_ECOLI |
| 228_plasmid_AA831 | arsA | *Phytobacter diazotrophicus* | Pd-PT4 | 2 | EILAGM_0044 | BAC0030\|arsA\|sp\|P52145\|ARSA2_ECOLX | 95.883 | 583 | 24 | 0 | 1 | 583 | 1 | 583 | 0 | 1143 | 100 | BAC0030\|arsA\|sp\|P52145\|ARSA2_ECOLX |
| 228_plasmid_AA831 | arsA | *Phytobacter diazotrophicus* | Pd-PT4 | 2 | EILAGM_0201 | BAC0030\|arsA\|sp\|P52145\|ARSA2_ECOLX | 91.938 | 583 | 47 | 0 | 1 | 583 | 1 | 583 | 0 | 1093 | 100 | BAC0030\|arsA\|sp\|P52145\|ARSA2_ECOLX |
| 228_plasmid_AA831 | arsB | *Phytobacter diazotrophicus* | Pd-PT4 | 2 | EILAGM_0043 | BAC0576\|arsB\|sp\|P52146\|ARSB2_ECOLX | 98.601 | 429 | 6 | 0 | 1 | 429 | 1 | 429 | 0 | 817 | 100 | BAC0576\|arsB\|sp\|P52146\|ARSB2_ECOLX |
| 228_plasmid_AA831 | arsB | *Phytobacter diazotrophicus* | Pd-PT4 | 2 | EILAGM_0202 | sp\|P0AB93\|ARSB_ECOLI | 97.669 | 429 | 10 | 0 | 1 | 429 | 1 | 429 | 0 | 813 | 100 | sp\|P0AB93\|ARSB_ECOLI |
| 228_plasmid_AA831 | arsC | *Phytobacter diazotrophicus* | Pd-PT4 | 2 | EILAGM_0042 | BAC0583\|arsC\|sp\|P52147\|ARSC2_ECOLX | 97.163 | 141 | 4 | 0 | 1 | 141 | 1 | 141 | 4.85e-100 | 278 | 100 | BAC0583\|arsC\|sp\|P52147\|ARSC2_ECOLX |
| 228_plasmid_AA831 | arsC | *Phytobacter diazotrophicus* | Pd-PT4 | 2 | EILAGM_0203 | sp\|P0AB96\|ARSC_ECOLI | 94.286 | 140 | 8 | 0 | 1 | 140 | 1 | 140 | 1.36e-98 | 275 | 98 | sp\|P0AB96\|ARSC_ECOLI |
| 228_plasmid_AA831 | arsD | *Phytobacter diazotrophicus* | Pd-PT4 | 2 | EILAGM_0045 | BAC0587\|arsD\|sp\|P52148\|ARSD2_ECOLX | 94.167 | 120 | 7 | 0 | 1 | 120 | 1 | 120 | 1.8e-84 | 237 | 100 | BAC0587\|arsD\|sp\|P52148\|ARSD2_ECOLX |
| 228_plasmid_AA831 | arsD | *Phytobacter diazotrophicus* | Pd-PT4 | 2 | EILAGM_0200 | BAC0587\|arsD\|sp\|P52148\|ARSD2_ECOLX | 90.833 | 120 | 11 | 0 | 1 | 120 | 1 | 120 | 2.9e-82 | 232 | 100 | BAC0587\|arsD\|sp\|P52148\|ARSD2_ECOLX |
| 228_plasmid_AA831 | arsR | *Phytobacter diazotrophicus* | Pd-PT4 | 2 | EILAGM_0046 | BAC0591\|arsR\|sp\|P52144\|ARSR2_ECOLX | 98.291 | 117 | 2 | 0 | 1 | 117 | 1 | 117 | 8.36e-83 | 233 | 100 | BAC0591\|arsR\|sp\|P52144\|ARSR2_ECOLX |
| 228_plasmid_AA831 | arsR | *Phytobacter diazotrophicus* | Pd-PT4 | 2 | EILAGM_0199 | BAC0591\|arsR\|sp\|P52144\|ARSR2_ECOLX | 95.726 | 117 | 5 | 0 | 1 | 117 | 1 | 117 | 2.6e-80 | 226 | 100 | BAC0591\|arsR\|sp\|P52144\|ARSR2_ECOLX |
| 228_plasmid_AA831 | chrA | *Phytobacter diazotrophicus* | Pd-PT4 | 2 | EILAGM_0135 | tr\|A0ABN6LZT4\|A0ABN6LZT4_9ENTR | 100 | 459 | 0 | 0 | 1 | 459 | 1 | 459 | 0 | 901 | 100 | tr\|A0ABN6LZT4\|A0ABN6LZT4_9ENTR |
| 228_plasmid_AA831 | chrB | *Phytobacter diazotrophicus* | Pd-PT4 | 2 | EILAGM_0134 | tr\|A0ABN6LZX9\|A0ABN6LZX9_9ENTR | 100 | 325 | 0 | 0 | 1 | 325 | 1 | 325 | 0 | 665 | 100 | tr\|A0ABN6LZX9\|A0ABN6LZX9_9ENTR |
| 228_plasmid_AA831 | ncrA | *Phytobacter diazotrophicus* | Pd-PT4 | 2 | EILAGM_0130 | BAC0263\|ncrA\|tr\|Q06VT3\|Q06VT3_9BACT | 100 | 432 | 0 | 0 | 1 | 432 | 1 | 432 | 0 | 865 | 100 | BAC0263\|ncrA\|tr\|Q06VT3\|Q06VT3_9BACT |
| 228_plasmid_AA831 | ncrB | *Phytobacter diazotrophicus* | Pd-PT4 | 2 | EILAGM_0129 | BAC0264\|ncrB\|tr\|Q06VT2\|Q06VT2_9BACT | 100 | 89 | 0 | 0 | 1 | 89 | 1 | 89 | 1.15e-61 | 177 | 100 | BAC0264\|ncrB\|tr\|Q06VT2\|Q06VT2_9BACT |
| 228_plasmid_AA831 | ncrC | *Phytobacter diazotrophicus* | Pd-PT4 | 2 | EILAGM_0128 | BAC0265\|ncrC\|tr\|D5CKG5\|D5CKG5_ENTCC | 100 | 376 | 0 | 0 | 1 | 376 | 1 | 376 | 0 | 768 | 100 | BAC0265\|ncrC\|tr\|D5CKG5\|D5CKG5_ENTCC |
| 228_plasmid_AA831 | ncrY | *Phytobacter diazotrophicus* | Pd-PT4 | 2 | EILAGM_0127 | BAC0266\|ncrY\|tr\|Q06VT0\|Q06VT0_9BACT | 100 | 136 | 0 | 0 | 1 | 136 | 5 | 140 | 1,67E-85 | 282 | 100 | BAC0266\|ncrY\|tr\|Q06VT0\|Q06VT0_9BACT |
| 228_plasmid_AA831 | pcoA | *Phytobacter diazotrophicus* | Pd-PT4 | 2 | EILAGM_0073 | BAC0303\|pcoA\|sp\|Q47452\|PCOA_ECOLX | 99.835 | 605 | 1 | 0 | 1 | 605 | 1 | 605 | 0 | 1254 | 100 | BAC0303\|pcoA\|sp\|Q47452\|PCOA_ECOLX |
| 228_plasmid_AA831 | pcoB | *Phytobacter diazotrophicus* | Pd-PT4 | 2 | EILAGM_0072 | BAC0304\|pcoB\|sp\|Q47453\|PCOB_ECOLX | 99.662 | 296 | 1 | 0 | 3 | 298 | 1 | 296 | 0 | 608 | 99 | BAC0304\|pcoB\|sp\|Q47453\|PCOB_ECOLX |
| 228_plasmid_AA831 | pcoC | *Phytobacter diazotrophicus* | Pd-PT4 | 2 | EILAGM_0071 | BAC0305\|pcoC\|sp\|Q47454\|PCOC_ECOLX | 100 | 126 | 0 | 0 | 1 | 126 | 1 | 126 | 1,04E-75 | 256 | 100 | BAC0305\|pcoC\|sp\|Q47454\|PCOC_ECOLX |
| 228_plasmid_AA831 | pcoD | *Phytobacter diazotrophicus* | Pd-PT4 | 2 | EILAGM_0070 | BAC0306\|pcoD\|sp\|Q47455\|PCOD_ECOLX | 100 | 309 | 0 | 0 | 1 | 309 | 1 | 309 | 0 | 612 | 100 | BAC0306\|pcoD\|sp\|Q47455\|PCOD_ECOLX |
| 228_plasmid_AA831 | pcoE | *Phytobacter diazotrophicus* | Pd-PT4 | 2 | EILAGM_0067 | BAC0307\|pcoE\|sp\|Q47459\|PCOE_ECOLX | 90.972 | 144 | 13 | 0 | 1 | 144 | 1 | 144 | 1.94e-83 | 237 | 100 | BAC0307\|pcoE\|sp\|Q47459\|PCOE_ECOLX |
| 228_plasmid_AA831 | pcoR | *Phytobacter diazotrophicus* | Pd-PT4 | 2 | EILAGM_0069 | BAC0308\|pcoR\|sp\|Q47456\|PCOR_ECOLX | 100 | 226 | 0 | 0 | 1 | 226 | 1 | 226 | 6,75E-153 | 457 | 100 | BAC0308\|pcoR\|sp\|Q47456\|PCOR_ECOLX |
| 228_plasmid_AA831 | pcoS | *Phytobacter diazotrophicus* | Pd-PT4 | 2 | EILAGM_0068 | BAC0309\|pcoS\|sp\|Q47457\|PCOS_ECOLX | 98.712 | 466 | 6 | 0 | 1 | 466 | 1 | 466 | 0 | 945 | 100 | BAC0309\|pcoS\|sp\|Q47457\|PCOS_ECOLX |
| 228_plasmid_AA831 | silA | *Phytobacter diazotrophicus* | Pd-PT4 | 2 | EILAGM_0080 | BAC0341\|silA\|sp\|Q9ZHC9\|SILA_SALTM | 99.046 | 1048 | 10 | 0 | 1 | 1048 | 1 | 1048 | 0 | 2099 | 100 | BAC0341\|silA\|sp\|Q9ZHC9\|SILA_SALTM |
| 228_plasmid_AA831 | silB | *Phytobacter diazotrophicus* | Pd-PT4 | 2 | EILAGM_0081 | BAC0342\|silB\|sp\|Q9ZHD0\|SILB_SALTM | 95.814 | 430 | 18 | 0 | 1 | 430 | 1 | 430 | 0 | 855 | 100 | BAC0342\|silB\|sp\|Q9ZHD0\|SILB_SALTM |
| 228_plasmid_AA831 | silC | *Phytobacter diazotrophicus* | Pd-PT4 | 2 | EILAGM_0083 | BAC0343\|silC\|sp\|Q9ZHD2\|SILC_SALTM | 96.746 | 461 | 15 | 0 | 1 | 461 | 1 | 461 | 0 | 908 | 100 | BAC0343\|silC\|sp\|Q9ZHD2\|SILC_SALTM |
| 228_plasmid_AA831 | silE | *Phytobacter diazotrophicus* | Pd-PT4 | 2 | EILAGM_0005 | BAC0344\|silE\|sp\|Q9Z4N3\|SILE_SALTM | 83.654 | 104 | 17 | 0 | 1 | 104 | 40 | 143 | 2,62E-45 | 179 | 100 | BAC0344\|silE\|sp\|Q9Z4N3\|SILE_SALTM |
| 228_plasmid_AA831 | silE | *Phytobacter diazotrophicus* | Pd-PT4 | 2 | EILAGM_0086 | BAC0344\|silE\|sp\|Q9Z4N3\|SILE_SALTM | 80.42 | 143 | 28 | 0 | 1 | 143 | 1 | 143 | 1.19e-84 | 239 | 100 | BAC0344\|silE\|sp\|Q9Z4N3\|SILE_SALTM |
| 228_plasmid_AA831 | silF | *Phytobacter diazotrophicus* | Pd-PT4 | 2 | EILAGM_0082 | tr\|R4WBT7\|R4WBT7_KLEPN | 97.436 | 117 | 3 | 0 | 1 | 117 | 1 | 117 | 1.37e-82 | 232 | 100 | tr\|R4WBT7\|R4WBT7_KLEPN |
| 228_plasmid_AA831 | silP | *Phytobacter diazotrophicus* | Pd-PT4 | 2 | EILAGM_0078 | BAC0346\|silP\|sp\|Q9ZHC7\|SILP_SALTM | 97.052 | 814 | 23 | 1 | 1 | 813 | 11 | 824 | 0 | 1610 | 100 | BAC0346\|silP\|sp\|Q9ZHC7\|SILP_SALTM |
| 228_plasmid_AA831 | silR | *Phytobacter diazotrophicus* | Pd-PT4 | 2 | EILAGM_0084 | BAC0347\|silR\|sp\|Q9ZHD3\|SILR_SALTM | 92.105 | 228 | 16 | 2 | 1 | 226 | 1 | 228 | 1,10E-135 | 416 | 100 | BAC0347\|silR\|sp\|Q9ZHD3\|SILR_SALTM |
| 228_plasmid_AA831 | silS | *Phytobacter diazotrophicus* | Pd-PT4 | 2 | EILAGM_0085 | BAC0348\|silS\|sp\|Q9ZHD4\|SILS_SALTM | 92.915 | 494 | 31 | 3 | 1 | 490 | 1 | 494 | 0 | 923 | 99 | BAC0348\|silS\|sp\|Q9ZHD4\|SILS_SALTM |
| 228_plasmid_AA831 | terA | *Phytobacter diazotrophicus* | Pd-PT4 | 2 | EILAGM_0015 | BAC0386\|terA\|sp\|P18778\|TERA_ALCSP | 85.58 | 319 | 44 | 1 | 6 | 324 | 23 | 339 | 0 | 527 | 98 | BAC0386\|terA\|sp\|P18778\|TERA_ALCSP |
| 228_plasmid_AA831 | terC | *Phytobacter diazotrophicus* | Pd-PT4 | 2 | EILAGM_0013 | BAC0388\|terC\|sp\|P18780\|TERC_ALCSP | 95.376 | 346 | 16 | 0 | 1 | 346 | 1 | 346 | 0 | 664 | 100 | BAC0388\|terC\|sp\|P18780\|TERC_ALCSP |
| 228_plasmid_AA831 | terD | *Phytobacter diazotrophicus* | Pd-PT4 | 2 | EILAGM_0012 | BAC0389\|terD\|sp\|P18781\|TERD_ALCSP | 95.833 | 192 | 8 | 0 | 1 | 192 | 1 | 192 | 3.93e-137 | 376 | 100 | BAC0389\|terD\|sp\|P18781\|TERD_ALCSP |
| 228_plasmid_AA831 | terE | *Phytobacter diazotrophicus* | Pd-PT4 | 2 | EILAGM_0011 | BAC0390\|terE\|sp\|P18782\|TERE_ALCSP | 92.67 | 191 | 14 | 0 | 1 | 191 | 1 | 191 | 1,31E-116 | 365 | 100 | BAC0390\|terE\|sp\|P18782\|TERE_ALCSP |
| 228_plasmid_AA831 | terZ | *Phytobacter diazotrophicus* | Pd-PT4 | 2 | EILAGM_0017 | BAC0392\|terZ\|sp\|Q52353\|TERZ_SERMA | 84.375 | 192 | 30 | 0 | 1 | 192 | 1 | 192 | 2,11E-96 | 314 | 99 | BAC0392\|terZ\|sp\|Q52353\|TERZ_SERMA |
| 248_chromosome | acrA | *Phytobacter diazotrophicus* | Pu-PT4c | | KAGDDJ_04229 | BAC0005\|acrA\|sp\|P0AE06\|ACRA_ECOLI | 84.171 | 398 | 62 | 1 | 1 | 398 | 1 | 397 | 0 | 642 | 100 | BAC0005\|acrA\|sp\|P0AE06\|ACRA_ECOLI |
| 248_chromosome | acrB | *Phytobacter diazotrophicus* | Pu-PT4c | | KAGDDJ_04230 | BAC0006\|acrB\|sp\|P31224\|ACRB_ECOLI | 89.323 | 1049 | 112 | 0 | 1 | 1049 | 1 | 1049 | 0 | 1910 | 100 | BAC0006\|acrB\|sp\|P31224\|ACRB_ECOLI |
| 248_chromosome | acrD | *Phytobacter diazotrophicus* | Pu-PT4c | | KAGDDJ_01476 | BAC0563\|acrD\|tr\|Q8ZN77\|Q8ZN77_SALTY | 90.821 | 1035 | 95 | 0 | 1 | 1035 | 1 | 1035 | 0 | 1949 | 99 | BAC0563\|acrD\|tr\|Q8ZN77\|Q8ZN77_SALTY |
| 248_chromosome | actP/yjcG | *Phytobacter diazotrophicus* | Pu-PT4c | | KAGDDJ_05041 | BAC0564\|actP/yjcG\|sp\|P32705\|ACTP_ECOL | 90.71 | 549 | 51 | 0 | 1 | 549 | 1 | 549 | 0 | 1009 | 100 | BAC0564\|actP/yjcG\|sp\|P32705\|ACTP_ECOLI |
| 248_chromosome | arsB | *Phytobacter diazotrophicus* | Pu-PT4c | | KAGDDJ_02497 | BAC0578\|arsB\|tr\|O50594\|O50594_ACIMU | 95.571 | 429 | 19 | 0 | 1 | 429 | 1 | 429 | 0 | 793 | 100 | BAC0578\|arsB\|tr\|O50594\|O50594_ACIMU |
| 248_chromosome | arsC | *Phytobacter diazotrophicus* | Pu-PT4c | | KAGDDJ_02498 | BAC0584\|arsC\|sp\|O50595\|ARSC_ACIMA | 94.326 | 141 | 8 | 0 | 1 | 141 | 1 | 141 | 6,54E-83 | 275 | 100 | BAC0584\|arsC\|sp\|O50595\|ARSC_ACIMA |
| 248_chromosome | arsR | *Phytobacter diazotrophicus* | Pu-PT4c | | KAGDDJ_02496 | BAC0589\|arsR\|sp\|P15905\|ARSR1_ECOLX | 88.793 | 116 | 13 | 0 | 1 | 116 | 2 | 117 | 9.42e-76 | 215 | 100 | BAC0589\|arsR\|sp\|P15905\|ARSR1_ECOLX |
| 248_chromosome | baeR | *Phytobacter diazotrophicus* | Pu-PT4c | | KAGDDJ_01780 | BAC0039\|baeR\|sp\|P69228\|BAER_ECOLI | 93.75 | 240 | 15 | 0 | 1 | 240 | 1 | 240 | 6,00E-154 | 461 | 100 | BAC0039\|baeR\|sp\|P69228\|BAER_ECOLI |
| 248_chromosome | bcr | *Phytobacter diazotrophicus* | Pu-PT4c | | KAGDDJ_01692 | BAC0041\|bcr\|sp\|P28246\|BCR_ECOLI | 85.859 | 396 | 56 | 0 | 1 | 396 | 1 | 396 | 0 | 662 | 99 | BAC0041\|bcr\|sp\|P28246\|BCR_ECOLI |
| 248_chromosome | copA | *Phytobacter diazotrophicus* | Pu-PT4c | | KAGDDJ_04208 | BAC0725\|copA\|sp\|Q59385\|COPA_ECOLI | 85.132 | 834 | 123 | 1 | 1 | 833 | 1 | 834 | 0 | 1392 | 100 | BAC0725\|copA\|sp\|Q59385\|COPA_ECOLI |
| 248_chromosome | corA | *Phytobacter diazotrophicus* | Pu-PT4c | | KAGDDJ_05216 | BAC0641\|corA\|sp\|P0A2R8\|CORA_SALTY | 95.253 | 316 | 15 | 0 | 1 | 316 | 1 | 316 | 0 | 616 | 100 | BAC0641\|corA\|sp\|P0A2R8\|CORA_SALTY |
| 248_chromosome | corC | *Phytobacter diazotrophicus* | Pu-PT4c | | KAGDDJ_03866 | BAC0088\|corC\|sp\|P0A2L3\|CORC_SALTY | 93.836 | 292 | 17 | 1 | 1 | 291 | 1 | 292 | 0 | 529 | 100 | BAC0088\|corC\|sp\|P0A2L3\|CORC_SALTY |
| 248_chromosome | corD | *Phytobacter diazotrophicus* | Pu-PT4c | | KAGDDJ_04623 | BAC0644\|corD\|sp\|Q56017\|APAG_SALTY | 85.6 | 125 | 18 | 0 | 1 | 125 | 1 | 125 | 1,25E-61 | 221 | 100 | BAC0644\|corD\|sp\|Q56017\|APAG_SALTY |
| 248_chromosome | cpxA | *Phytobacter diazotrophicus* | Pu-PT4c | | KAGDDJ_05334 | BAC0532\|cpxA\|tr\|C4WZK5\|C4WZK5_KLEPN | 94.53 | 457 | 25 | 0 | 1 | 457 | 1 | 457 | 0 | 822 | 100 | BAC0532\|cpxA\|tr\|C4WZK5\|C4WZK5_KLEPN |
| 248_chromosome | cpxR | *Phytobacter diazotrophicus* | Pu-PT4c | | KAGDDJ_05333 | BAC0533\|cpxR\|tr\|C4WZK6\|C4WZK6_KLEPN | 96.121 | 232 | 9 | 0 | 1 | 232 | 1 | 232 | 4.62e-155 | 425 | 100 | BAC0533\|cpxR\|tr\|C4WZK6\|C4WZK6_KLEPN |
| 248_chromosome | cueR/ybbI | *Phytobacter diazotrophicus* | Pu-PT4c | | KAGDDJ_04207 | BAC0105\|cueR/ybbI\|sp\|P0A9G4\|CUER_ECO | 84.328 | 134 | 21 | 0 | 1 | 134 | 1 | 134 | 2.71e-86 | 243 | 97 | BAC0105\|cueR/ybbI\|sp\|P0A9G4\|CUER_ECOL |
| 248_chromosome | cutA | *Phytobacter diazotrophicus* | Pu-PT4c | | KAGDDJ_04998 | BAC0113\|cutA\|sp\|P69488\|CUTA_ECOLI | 80.392 | 102 | 20 | 0 | 6 | 107 | 11 | 112 | 8.94e-61 | 177 | 95 | BAC0113\|cutA\|sp\|P69488\|CUTA_ECOLI |
| 248_chromosome | cutE/lnt | *Phytobacter diazotrophicus* | Pu-PT4c | | KAGDDJ_03867 | BAC0115\|cutE/lnt\|sp\|P23930\|LNT_ECOLI | 82.812 | 512 | 88 | 0 | 1 | 512 | 1 | 512 | 0 | 878 | 100 | BAC0115\|cutE/lnt\|sp\|P23930\|LNT_ECOLI |
| 248_chromosome | dsbA | *Phytobacter diazotrophicus* | Pu-PT4c | | KAGDDJ_05396 | BAC0136\|dsbA\|sp\|P0AEG4\|DSBA_ECOLI | 80.769 | 208 | 39 | 1 | 1 | 207 | 1 | 208 | 3,51E-114 | 360 | 100 | BAC0136\|dsbA\|sp\|P0AEG4\|DSBA_ECOLI |
| 248_chromosome | dsbB | *Phytobacter diazotrophicus* | Pu-PT4c | | KAGDDJ_03275 | BAC0137\|dsbB\|sp\|P0A6M2\|DSBB_ECOLI | 82.386 | 176 | 31 | 0 | 1 | 176 | 1 | 176 | 6,46E-97 | 311 | 100 | BAC0137\|dsbB\|sp\|P0A6M2\|DSBB_ECOLI |
| 248_chromosome | dsbC | *Phytobacter diazotrophicus* | Pu-PT4c | | KAGDDJ_00974 | BAC0138\|dsbC\|sp\|P0AEG6\|DSBC_ECOLI | 81.435 | 237 | 43 | 1 | 1 | 237 | 1 | 236 | 3,10E-132 | 408 | 100 | BAC0138\|dsbC\|sp\|P0AEG6\|DSBC_ECOLI |
| 248_chromosome | emmdR | *Phytobacter diazotrophicus* | Pu-PT4c | | KAGDDJ_01969 | BAC0146\|emmdR\|tr\|D5CJ69\|D5CJ69_ENTC | 89.542 | 459 | 48 | 0 | 1 | 459 | 1 | 459 | 0 | 825 | 99 | BAC0146\|emmdR\|tr\|D5CJ69\|D5CJ69_ENTCC |
| 248_chromosome | emrA | *Phytobacter diazotrophicus* | Pu-PT4c | | KAGDDJ_01250 | BAC0147\|emrA\|sp\|P27303\|EMRA_ECOLI | 83.077 | 390 | 66 | 0 | 1 | 390 | 1 | 390 | 0 | 659 | 100 | BAC0147\|emrA\|sp\|P27303\|EMRA_ECOLI |
| 248_chromosome | emrB | *Phytobacter diazotrophicus* | Pu-PT4c | | KAGDDJ_01249 | BAC0148\|emrB\|sp\|P0AEJ0\|EMRB_ECOLI | 94.024 | 502 | 30 | 0 | 1 | 502 | 1 | 502 | 0 | 939 | 98 | BAC0148\|emrB\|sp\|P0AEJ0\|EMRB_ECOLI |
| 248_chromosome | emrD | *Phytobacter diazotrophicus* | Pu-PT4c | | KAGDDJ_00027 | BAC0149\|emrD\|sp\|P31442\|EMRD_ECOLI | 82.188 | 393 | 69 | 1 | 1 | 393 | 1 | 392 | 0 | 567 | 95 | BAC0149\|emrD\|sp\|P31442\|EMRD_ECOLI |
| 248_chromosome | emrR | *Phytobacter diazotrophicus* | Pu-PT4c | | KAGDDJ_01251 | BAC0559\|emrR\|sp\|P0ACR9\|MPRA_ECOLI | 90.857 | 175 | 16 | 0 | 1 | 175 | 1 | 175 | 4.55e-121 | 334 | 99 | BAC0559\|emrR\|sp\|P0ACR9\|MPRA_ECOLI |
| 248_chromosome | fabI | *Phytobacter diazotrophicus* | Pu-PT4c | | KAGDDJ_02913 | BAC0156\|fabI\|sp\|P0AEK4\|FABI_ECOLI | 93.893 | 262 | 16 | 0 | 1 | 262 | 1 | 262 | 0 | 510 | 100 | BAC0156\|fabI\|sp\|P0AEK4\|FABI_ECOLI |
| 248_chromosome | fieF/yiip | *Phytobacter diazotrophicus* | Pu-PT4c | | KAGDDJ_05331 | BAC0167\|fieF/yiip\|sp\|P69380\|FIEF_ECOLI | 88.014 | 292 | 35 | 0 | 1 | 292 | 1 | 292 | 0 | 516 | 99 | BAC0167\|fieF/yiip\|sp\|P69380\|FIEF_ECOLI |
| 248_chromosome | glpF | *Phytobacter diazotrophicus* | Pu-PT4c | | KAGDDJ_05318 | BAC0181\|glpF\|sp\|P0AER0\|GLPF_ECOLI | 89.362 | 282 | 29 | 1 | 1 | 282 | 1 | 281 | 0 | 515 | 100 | BAC0181\|glpF\|sp\|P0AER0\|GLPF_ECOLI |
| 248_chromosome | ibpA | *Phytobacter diazotrophicus* | Pu-PT4c | | KAGDDJ_00017 | BAC0194\|ibpA\|sp\|P0C054\|IBPA_ECOLI | 94.161 | 137 | 8 | 0 | 1 | 137 | 1 | 137 | 9,34E-80 | 265 | 100 | BAC0194\|ibpA\|sp\|P0C054\|IBPA_ECOLI |
| 248_chromosome | ibpB | *Phytobacter diazotrophicus* | Pu-PT4c | | KAGDDJ_00018 | BAC0195\|ibpB\|sp\|P0C058\|IBPB_ECOLI | 80.282 | 142 | 28 | 0 | 1 | 142 | 1 | 142 | 1.6e-85 | 242 | 100 | BAC0195\|ibpB\|sp\|P0C058\|IBPB_ECOLI |
| 248_chromosome | iclR | *Phytobacter diazotrophicus* | Pu-PT4c | | KAGDDJ_05115 | BAC0196\|iclR\|sp\|P16528\|ICLR_ECOLI | 87.591 | 274 | 34 | 0 | 1 | 274 | 1 | 274 | 0 | 497 | 99 | BAC0196\|iclR\|sp\|P16528\|ICLR_ECOLI |

| | | | | | | | | | | | | | | | | | | |
|---|---|---|---|---|---|---|---|---|---|---|---|---|---|---|---|---|---|---|
| 248_chromosome | kexD | *Phytobacter diazotrophicus* | Pu-PT4c | | KAGDDJ_02405 | BAC0492\|kexD\|tr\|A6TA71\|A6TA71_KLEP7 | 86.307 | 1037 | 142 | 0 | 1 | 1037 | 1 | 1037 | 0 | 1841 | 99 | BAC0492\|kexD\|tr\|A6TA71\|A6TA71_KLEP7 |
| 248_chromosome | kpnE | *Phytobacter diazotrophicus* | Pu-PT4c | | KAGDDJ_02522 | BAC0476\|kpnE\|tr\|C4X7Z3\|C4X7Z3_KLEPN | 81.667 | 120 | 22 | 0 | 1 | 120 | 1 | 120 | 1.69e-65 | 189 | 100 | BAC0476\|kpnE\|tr\|C4X7Z3\|C4X7Z3_KLEPN |
| 248_chromosome | kpnF | *Phytobacter diazotrophicus* | Pu-PT4c | | KAGDDJ_02523 | BAC0477\|kpnF\|tr\|C4X7Z4\|C4X7Z4_KLEPN | 82.569 | 109 | 19 | 0 | 1 | 109 | 1 | 109 | 3.51e-62 | 180 | 100 | BAC0477\|kpnF\|tr\|C4X7Z4\|C4X7Z4_KLEPN |
| 248_chromosome | kpnO | *Phytobacter diazotrophicus* | Pu-PT4c | | KAGDDJ_01670 | BAC0529\|kpnO\|tr\|C4XBC3\|C4XBC3_KLEPN | 82.4 | 375 | 54 | 3 | 1 | 373 | 1 | 365 | 0 | 609 | 100 | BAC0529\|kpnO\|tr\|C4XBC3\|C4XBC3_KLEPN |
| 248_chromosome | marA | *Phytobacter diazotrophicus* | Pu-PT4c | | KAGDDJ_02627 | BAC0560\|marA\|sp\|P0ACH5\|MARA_ECOLI | 92.126 | 127 | 10 | 0 | 1 | 127 | 1 | 127 | 2,63E-71 | 245 | 100 | BAC0560\|marA\|sp\|P0ACH5\|MARA_ECOLI |
| 248_chromosome | marR | *Phytobacter diazotrophicus* | Pu-PT4c | | KAGDDJ_02628 | BAC0561\|marR\|sp\|P27245\|MARR_ECOLI | 87.5 | 144 | 18 | 0 | 11 | 154 | 1 | 144 | 5,68E-79 | 266 | 94 | BAC0561\|marR\|sp\|P27245\|MARR_ECOLI |
| 248_chromosome | mdfA/cmr | *Phytobacter diazotrophicus* | Pu-PT4c | | KAGDDJ_03663 | BAC0208\|mdfA/cmr\|sp\|P0AEY8\|MDFA_ECO | 86.797 | 409 | 54 | 0 | 1 | 409 | 1 | 409 | 0 | 712 | 99 | BAC0208\|mdfA/cmr\|sp\|P0AEY8\|MDFA_ECOL |
| 248_chromosome | mdtB/yegN | *Phytobacter diazotrophicus* | Pu-PT4c | | KAGDDJ_01784 | BAC0211\|mdtB/yegN\|sp\|P76398\|MDTB_ECO | 90.288 | 1040 | 101 | 0 | 1 | 1040 | 1 | 1040 | 0 | 1839 | 100 | BAC0211\|mdtB/yegN\|sp\|P76398\|MDTB_ECO |
| 248_chromosome | mdtC/yegO | *Phytobacter diazotrophicus* | Pu-PT4c | | KAGDDJ_01783 | BAC0212\|mdtC/yegO\|sp\|P76399\|MDTC_EC | 89.659 | 1025 | 106 | 0 | 1 | 1025 | 1 | 1025 | 0 | 1822 | 100 | BAC0212\|mdtC/yegO\|sp\|P76399\|MDTC_ECO |
| 248_chromosome | mdtG/yceE | *Phytobacter diazotrophicus* | Pu-PT4c | | KAGDDJ_02078 | BAC0215\|mdtG/yceE\|sp\|P25744\|MDTG_EC | 83.168 | 404 | 68 | 0 | 2 | 405 | 5 | 408 | 0 | 660 | 99 | BAC0215\|mdtG/yceE\|sp\|P25744\|MDTG_ECO |
| 248_chromosome | mdtK/ydhE | *Phytobacter diazotrophicus* | Pu-PT4c | | KAGDDJ_02309 | BAC0218\|mdtK/ydhE\|sp\|P37340\|MDTK_ECO | 89.497 | 457 | 48 | 0 | 1 | 457 | 1 | 457 | 0 | 815 | 100 | BAC0218\|mdtK/ydhE\|sp\|P37340\|MDTK_ECO |
| 248_chromosome | mgtA | *Phytobacter diazotrophicus* | Pu-PT4c | | KAGDDJ_04872 | BAC0087\|mgtA\|sp\|P0ABB8\|ATMA_ECOLI | 85.017 | 901 | 132 | 1 | 1 | 901 | 1 | 898 | 0 | 1599 | 100 | BAC0087\|mgtA\|sp\|P0ABB8\|ATMA_ECOLI |
| 248_chromosome | mntH/yfeP | *Phytobacter diazotrophicus* | Pu-PT4c | | KAGDDJ_01518 | BAC0251\|mntH/yfeP\|sp\|P0A769\|MNTH_ECO | 90.049 | 412 | 41 | 0 | 1 | 412 | 1 | 412 | 0 | 730 | 100 | BAC0251\|mntH/yfeP\|sp\|P0A769\|MNTH_ECO |
| 248_chromosome | mntP/yebN | *Phytobacter diazotrophicus* | Pu-PT4c | | KAGDDJ_03301 | BAC0252\|mntP/yebN\|sp\|P76264\|MNTP_ECO | 82.258 | 186 | 33 | 0 | 1 | 186 | 1 | 186 | 3.58e-113 | 315 | 99 | BAC0252\|mntP/yebN\|sp\|P76264\|MNTP_ECO |
| 248_chromosome | mntR | *Phytobacter diazotrophicus* | Pu-PT4c | | KAGDDJ_03724 | BAC0253\|mntR\|sp\|P0A9F1\|MNTR_ECOLI | 89.542 | 153 | 15 | 1 | 1 | 152 | 1 | 153 | 6,73E-81 | 269 | 97 | BAC0253\|mntR\|sp\|P0A9F1\|MNTR_ECOLI |
| 248_chromosome | modA | *Phytobacter diazotrophicus* | Pu-PT4c | | KAGDDJ_03783 | BAC0609\|modA\|sp\|P37329\|MODA_ECOLI | 84.314 | 255 | 40 | 0 | 1 | 255 | 1 | 255 | 1,48E-145 | 444 | 99 | BAC0609\|modA\|sp\|P37329\|MODA_ECOLI |
| 248_chromosome | modB | *Phytobacter diazotrophicus* | Pu-PT4c | | KAGDDJ_03782 | BAC0610\|modB\|sp\|P0AF01\|MODB_ECOLI | 91.703 | 229 | 19 | 0 | 1 | 229 | 1 | 229 | 1.23e-140 | 388 | 100 | BAC0610\|modB\|sp\|P0AF01\|MODB_ECOLI |
| 248_chromosome | modC | *Phytobacter diazotrophicus* | Pu-PT4c | | KAGDDJ_03781 | BAC0611\|modC\|sp\|P09833\|MODC_ECOLI | 85.795 | 352 | 50 | 0 | 1 | 352 | 1 | 352 | 0 | 582 | 100 | BAC0611\|modC\|sp\|P09833\|MODC_ECOLI |
| 248_chromosome | modE | *Phytobacter diazotrophicus* | Pu-PT4c | | KAGDDJ_03786 | BAC0608\|modE\|sp\|P0A9G8\|MODE_ECOLI | 81.679 | 262 | 48 | 0 | 1 | 262 | 1 | 262 | 1.03e-141 | 394 | 100 | BAC0608\|modE\|sp\|P0A9G8\|MODE_ECOLI |
| 248_chromosome | nfsA | *Phytobacter diazotrophicus* | Pu-PT4c | | KAGDDJ_03647 | BAC0540\|nfsA\|sp\|P17117\|NFSA_ECOLI | 82.083 | 240 | 43 | 0 | 1 | 240 | 1 | 240 | 1,13E-128 | 399 | 100 | BAC0540\|nfsA\|sp\|P17117\|NFSA_ECOLI |
| 248_chromosome | nikA | *Phytobacter diazotrophicus* | Pu-PT4c | | KAGDDJ_00338 | BAC0270\|nikA\|sp\|P33590\|NIKA_ECOLI | 81.071 | 523 | 99 | 0 | 1 | 523 | 2 | 524 | 0 | 901 | 100 | BAC0270\|nikA\|sp\|P33590\|NIKA_ECOLI |
| 248_chromosome | nikB | *Phytobacter diazotrophicus* | Pu-PT4c | | KAGDDJ_00337 | BAC0271\|nikB\|sp\|P33591\|NIKB_ECOLI | 83.758 | 314 | 51 | 0 | 1 | 314 | 1 | 314 | 0 | 545 | 100 | BAC0271\|nikB\|sp\|P33591\|NIKB_ECOLI |
| 248_chromosome | nikC | *Phytobacter diazotrophicus* | Pu-PT4c | | KAGDDJ_00336 | BAC0272\|nikC\|sp\|P0AFA9\|NIKC_ECOLI | 84.477 | 277 | 43 | 0 | 1 | 277 | 1 | 277 | 5.59e-163 | 449 | 100 | BAC0272\|nikC\|sp\|P0AFA9\|NIKC_ECOLI |
| 248_chromosome | nikR | *Phytobacter diazotrophicus* | Pu-PT4c | | KAGDDJ_00333 | BAC0275\|nikR\|sp\|P0A6Z6\|NIKR_ECOLI | 82.576 | 132 | 23 | 0 | 1 | 132 | 1 | 132 | 2,03E-52 | 199 | 89 | BAC0275\|nikR\|sp\|P0A6Z6\|NIKR_ECOLI |
| 248_chromosome | oqxA | *Phytobacter diazotrophicus* | Pu-PT4c | | KAGDDJ_03150 | BAC0294\|oqxA\|tr\|Q69HW3\|Q69HW3_ECOL | 90.537 | 391 | 37 | 0 | 1 | 391 | 1 | 391 | 0 | 682 | 100 | BAC0294\|oqxA\|tr\|Q69HW3\|Q69HW3_ECOLX |
| 248_chromosome | oqxB | *Phytobacter diazotrophicus* | Pu-PT4c | | KAGDDJ_03151 | BAC0295\|oqxB\|tr\|Q69HW2\|Q69HW2_ECOL | 96.952 | 1050 | 32 | 0 | 1 | 1050 | 1 | 1050 | 0 | 2056 | 100 | BAC0295\|oqxB\|tr\|Q69HW2\|Q69HW2_ECOLX |
| 248_chromosome | ostA/lptD | *Phytobacter diazotrophicus* | Pu-PT4c | | KAGDDJ_04619 | BAC0296\|ostA/lptD\|sp\|P31554\|LPTD_ECOL | 80.838 | 788 | 144 | 3 | 9 | 793 | 1 | 784 | 0 | 1347 | 99 | BAC0296\|ostA/lptD\|sp\|P31554\|LPTD_ECOLI |
| 248_chromosome | oxyRkp | *Phytobacter diazotrophicus* | Pu-PT4c | | KAGDDJ_05282 | BAC0536\|oxyRkp\|tr\|C4WZN6\|C4WZN6_KLE | 97.705 | 305 | 7 | 0 | 1 | 305 | 1 | 305 | 0 | 611 | 100 | BAC0536\|oxyRkp\|tr\|C4WZN6\|C4WZN6_KLEP |
| 248_chromosome | phoB | *Phytobacter diazotrophicus* | Pu-PT4c | | KAGDDJ_02156 | BAC0530\|phoB\|tr\|C4X6T6\|C4X6T6_KLEPN | 90.991 | 222 | 20 | 0 | 1 | 222 | 15 | 236 | 3,26E-136 | 417 | 99 | BAC0530\|phoB\|tr\|C4X6T6\|C4X6T6_KLEPN |
| 248_chromosome | phoR | *Phytobacter diazotrophicus* | Pu-PT4c | | KAGDDJ_02155 | BAC0531\|phoR\|tr\|C4X6T5\|C4X6T5_KLEPN | 81.12 | 482 | 90 | 1 | 1 | 481 | 1 | 482 | 0 | 828 | 99 | BAC0531\|phoR\|tr\|C4X6T5\|C4X6T5_KLEPN |
| 248_chromosome | pitA | *Phytobacter diazotrophicus* | Pu-PT4c | | KAGDDJ_00291 | BAC0312\|pitA\|sp\|P0AFJ7\|PITA_ECOLI | 86.172 | 499 | 68 | 1 | 1 | 498 | 1 | 499 | 0 | 848 | 100 | BAC0312\|pitA\|sp\|P0AFJ7\|PITA_ECOLI |
| 248_chromosome | pstA | *Phytobacter diazotrophicus* | Pu-PT4c | | KAGDDJ_05437 | BAC0315\|pstA\|sp\|P07654\|PSTA_ECOLI | 91.525 | 295 | 25 | 0 | 1 | 295 | 1 | 295 | 0 | 544 | 100 | BAC0315\|pstA\|sp\|P07654\|PSTA_ECOLI |
| 248_chromosome | pstB | *Phytobacter diazotrophicus* | Pu-PT4c | | KAGDDJ_05438 | BAC0316\|pstB\|sp\|P0AAH0\|PSTB_ECOLI | 97.276 | 257 | 7 | 0 | 1 | 257 | 1 | 257 | 0 | 526 | 100 | BAC0316\|pstB\|sp\|P0AAH0\|PSTB_ECOLI |
| 248_chromosome | pstC | *Phytobacter diazotrophicus* | Pu-PT4c | | KAGDDJ_05436 | BAC0317\|pstC\|sp\|P0AGH8\|PSTC_ECOLI | 94.671 | 319 | 17 | 0 | 1 | 319 | 1 | 319 | 0 | 592 | 100 | BAC0317\|pstC\|sp\|P0AGH8\|PSTC_ECOLI |
| 248_chromosome | pstS | *Phytobacter diazotrophicus* | Pu-PT4c | | KAGDDJ_05435 | BAC0318\|pstS\|sp\|P0AG82\|PSTS_ECOLI | 87.572 | 346 | 43 | 0 | 1 | 346 | 1 | 346 | 0 | 601 | 100 | BAC0318\|pstS\|sp\|P0AG82\|PSTS_ECOLI |
| 248_chromosome | rcnR/yohL | *Phytobacter diazotrophicus* | Pu-PT4c | | KAGDDJ_01394 | BAC0332\|rcnR/yohL\|sp\|P64530\|RCNR_ECO | 87.778 | 90 | 11 | 0 | 1 | 90 | 1 | 90 | 2,23E-39 | 161 | 100 | BAC0332\|rcnR/yohL\|sp\|P64530\|RCNR_ECOL |
| 248_chromosome | robA | *Phytobacter diazotrophicus* | Pu-PT4c | | KAGDDJ_04697 | BAC0334\|robA\|sp\|P0ACI0\|ROB_ECOLI | 82.007 | 289 | 52 | 0 | 1 | 289 | 1 | 289 | 0 | 498 | 100 | BAC0334\|robA\|sp\|P0ACI0\|ROB_ECOLI |
| 248_chromosome | rpoS | *Phytobacter diazotrophicus* | Pu-PT4c | | KAGDDJ_01141 | BAC0335\|rpoS\|sp\|P35540\|RPOS_SHIFL | 98.788 | 330 | 4 | 0 | 1 | 330 | 1 | 330 | 0 | 652 | 100 | BAC0335\|rpoS\|sp\|P35540\|RPOS_SHIFL |
| 248_chromosome | smdA | *Phytobacter diazotrophicus* | Pu-PT4c | | KAGDDJ_04261 | BAC0353\|smdA\|tr\|A7VN01\|A7VN01_SERMA | 81.261 | 587 | 110 | 0 | 1 | 587 | 1 | 587 | 0 | 953 | 100 | BAC0353\|smdA\|tr\|A7VN01\|A7VN01_SERMA |
| 248_chromosome | sodA | *Phytobacter diazotrophicus* | Pu-PT4c | | KAGDDJ_05338 | BAC0368\|sodA\|sp\|P00448\|SODM_ECOLI | 96.117 | 206 | 8 | 0 | 1 | 206 | 1 | 206 | 1,37E-135 | 414 | 100 | BAC0368\|sodA\|sp\|P00448\|SODM_ECOLI |
| 248_chromosome | sodB | *Phytobacter diazotrophicus* | Pu-PT4c | | KAGDDJ_02319 | BAC0707\|sodB\|sp\|P0AGD3\|SODF_ECOLI | 90.155 | 193 | 19 | 0 | 1 | 193 | 1 | 193 | 7,15E-118 | 365 | 100 | BAC0707\|sodB\|sp\|P0AGD3\|SODF_ECOLI |
| 248_chromosome | soxR | *Phytobacter diazotrophicus* | Pu-PT4c | | KAGDDJ_05051 | BAC0370\|soxR\|sp\|P0ACS2\|SOXR_ECOLI | 89.474 | 152 | 16 | 0 | 1 | 152 | 1 | 152 | 3,31E-85 | 282 | 100 | BAC0370\|soxR\|sp\|P0ACS2\|SOXR_ECOLI |
| 248_chromosome | soxS | *Phytobacter diazotrophicus* | Pu-PT4c | | KAGDDJ_05052 | BAC0371\|soxS\|sp\|P0A9E2\|SOXS_ECOLI | 90.476 | 105 | 10 | 0 | 1 | 105 | 1 | 105 | 3.8e-69 | 197 | 98 | BAC0371\|soxS\|sp\|P0A9E2\|SOXS_ECOLI |
| 248_chromosome | sugE | *Phytobacter diazotrophicus* | Pu-PT4c | | KAGDDJ_04982 | BAC0378\|sugE\|sp\|P69937\|SUGE_ECOLI | 87.5 | 104 | 13 | 0 | 1 | 104 | 1 | 104 | 3.75e-59 | 172 | 99 | BAC0378\|sugE\|sp\|P69937\|SUGE_ECOLI |
| 248_chromosome | tolC | *Phytobacter diazotrophicus* | Pu-PT4c | | KAGDDJ_00829 | BAC0393\|tolC\|sp\|P02930\|TOLC_ECOLI | 86.27 | 488 | 55 | 3 | 1 | 480 | 1 | 484 | 0 | 825 | 99 | BAC0393\|tolC\|sp\|P02930\|TOLC_ECOLI |
| 248_chromosome | ychH | *Phytobacter diazotrophicus* | Pu-PT4c | | KAGDDJ_03019 | BAC0434\|ychH\|sp\|P0AB49\|YCHH_ECOLI | 84.783 | 92 | 13 | 1 | 1 | 91 | 1 | 92 | 1,77E-29 | 137 | 100 | BAC0434\|ychH\|sp\|P0AB49\|YCHH_ECOLI |
| 248_chromosome | yieF | *Phytobacter diazotrophicus* | Pu-PT4c | | KAGDDJ_05445 | BAC0541\|yieF\|sp\|P0AGE6\|YIEF_ECOLI | 86.096 | 187 | 26 | 0 | 1 | 187 | 1 | 187 | 1,01E-105 | 337 | 99 | BAC0541\|yieF\|sp\|P0AGE6\|YIEF_ECOLI |
| 248_chromosome | zntR/yhdM | *Phytobacter diazotrophicus* | Pu-PT4c | | KAGDDJ_00508 | BAC0462\|zntR/yhdM\|sp\|P0ACS5\|ZNTR_ECO | 87.591 | 137 | 17 | 0 | 1 | 137 | 1 | 137 | 2.39e-90 | 254 | 99 | BAC0462\|zntR/yhdM\|sp\|P0ACS5\|ZNTR_ECO |
| 248_chromosome | znuB/yebI | *Phytobacter diazotrophicus* | Pu-PT4c | | KAGDDJ_03344 | BAC0464\|znuB/yebI\|sp\|P39832\|ZNUB_ECO | 93.487 | 261 | 17 | 0 | 1 | 261 | 1 | 261 | 2,13E-159 | 479 | 100 | BAC0464\|znuB/yebI\|sp\|P39832\|ZNUB_ECOL |
| 248_chromosome | znuC/yebM | *Phytobacter diazotrophicus* | Pu-PT4c | | KAGDDJ_03343 | BAC0465\|znuC/yebM\|sp\|P0A9X1\|ZNUC_EC | 88.4 | 250 | 29 | 0 | 1 | 250 | 1 | 250 | 5,21E-150 | 452 | 99 | BAC0465\|znuC/yebM\|sp\|P0A9X1\|ZNUC_ECO |
| 248_chromosome | zraR/hydH | *Phytobacter diazotrophicus* | Pu-PT4c | | KAGDDJ_05132 | BAC0467\|zraR/hydH\|sp\|P14375\|ZRAR_ECO | 83.521 | 443 | 71 | 1 | 1 | 443 | 1 | 441 | 0 | 746 | 100 | BAC0467\|zraR/hydH\|sp\|P14375\|ZRAR_ECOL |
| 248_chromosome | zupT/ygiE | *Phytobacter diazotrophicus* | Pu-PT4c | | KAGDDJ_00825 | BAC0469\|zupT/ygiE\|sp\|P0A8H3\|ZUPT_ECO | 88.803 | 259 | 27 | 1 | 1 | 259 | 1 | 257 | 9,00E-142 | 431 | 100 | BAC0469\|zupT/ygiE\|sp\|P0A8H3\|ZUPT_ECOL |
| 248_chromosome | zur/yjbK | *Phytobacter diazotrophicus* | Pu-PT4c | | KAGDDJ_05072 | BAC0470\|zur/yjbK\|sp\|P0AC51\|ZUR_ECOLI | 88.304 | 171 | 20 | 0 | 1 | 171 | 1 | 171 | 1.9e-114 | 317 | 100 | BAC0470\|zur/yjbK\|sp\|P0AC51\|ZUR_ECOLI |
| 248_plasmid_3 | arsA | *Phytobacter diazotrophicus* | Pu-PT4c | 41 | MFHOKA_0017 | BAC0030\|arsA\|sp\|P52145\|ARSA2_ECOLX | 99.142 | 583 | 5 | 0 | 1 | 583 | 1 | 583 | 0 | 1181 | 100 | BAC0030\|arsA\|sp\|P52145\|ARSA2_ECOLX |
| 248_plasmid_3 | arsB | *Phytobacter diazotrophicus* | Pu-PT4c | 41 | MFHOKA_0016 | BAC0576\|arsB\|sp\|P52146\|ARSB2_ECOLX | 99.301 | 429 | 3 | 0 | 1 | 429 | 1 | 429 | 0 | 820 | 100 | BAC0576\|arsB\|sp\|P52146\|ARSB2_ECOLX |
| 248_plasmid_3 | arsC | *Phytobacter diazotrophicus* | Pu-PT4c | 41 | MFHOKA_0015 | BAC0583\|arsC\|sp\|P52147\|ARSC2_ECOLX | 99.291 | 141 | 1 | 0 | 1 | 141 | 1 | 141 | 1.43e-102 | 285 | 100 | BAC0583\|arsC\|sp\|P52147\|ARSC2_ECOLX |
| 248_plasmid_3 | arsD | *Phytobacter diazotrophicus* | Pu-PT4c | 41 | MFHOKA_0018 | BAC0587\|arsD\|sp\|P52148\|ARSD2_ECOLX | 98.333 | 120 | 2 | 0 | 1 | 120 | 1 | 120 | 1,76E-71 | 245 | 100 | BAC0587\|arsD\|sp\|P52148\|ARSD2_ECOLX |
| 248_plasmid_3 | arsR | *Phytobacter diazotrophicus* | Pu-PT4c | 41 | MFHOKA_0019 | BAC0591\|arsR\|sp\|P52144\|ARSR2_ECOLX | 100 | 117 | 0 | 0 | 1 | 117 | 1 | 117 | 2.09e-84 | 237 | 100 | BAC0591\|arsR\|sp\|P52144\|ARSR2_ECOLX |
| 248_plasmid_3 | merA | *Phytobacter diazotrophicus* | Pu-PT4c | 41 | MFHOKA_0033 | sp\|Q51772\|MERA_PSEFL | 99.635 | 548 | 2 | 0 | 1 | 548 | 1 | 548 | 0 | 1105 | 100 | sp\|Q51772\|MERA_PSEFL |
| 248_plasmid_3 | merD | *Phytobacter diazotrophicus* | Pu-PT4c | 41 | MFHOKA_0034 | BAC0666\|merD\|tr\|O66018\|O66018_PSEST | 98.347 | 121 | 2 | 0 | 1 | 121 | 1 | 121 | 8.27e-83 | 233 | 100 | BAC0666\|merD\|tr\|O66018\|O66018_PSEST |
| 248_plasmid_3 | merE | *Phytobacter diazotrophicus* | Pu-PT4c | 41 | MFHOKA_0035 | BAC0672\|merE\|tr\|Q79BE4\|Q79BE4_PSEST | 100 | 78 | 0 | 0 | 1 | 78 | 1 | 78 | 3,10E-38 | 157 | 100 | BAC0672\|merE\|tr\|Q79BE4\|Q79BE4_PSEST |
| 248_plasmid_3 | merF | *Phytobacter diazotrophicus* | Pu-PT4c | 41 | MFHOKA_0032 | BAC0228\|merF\|tr\|Q2QCN0\|Q2QCN0_9PSED | 100 | 81 | 0 | 0 | 1 | 81 | 1 | 81 | 8,24E-40 | 159 | 100 | BAC0228\|merF\|tr\|Q2QCN0\|Q2QCN0_9PSED |
| 248_plasmid_3 | merP | *Phytobacter diazotrophicus* | Pu-PT4c | 41 | MFHOKA_0031 | sp\|Q51770\|MERP_PSEFL | 100 | 91 | 0 | 0 | 1 | 91 | 1 | 91 | 4.01e-62 | 179 | 100 | sp\|Q51770\|MERP_PSEFL |
| 248_plasmid_3 | merR2 | *Phytobacter diazotrophicus* | Pu-PT4c | 41 | MFHOKA_0029 | BAC0688\|merR2\|tr\|Q79B70\|Q79B70_PSEST | 94.444 | 144 | 8 | 0 | 1 | 144 | 1 | 144 | 1,18E-85 | 283 | 100 | BAC0688\|merR2\|tr\|Q79B70\|Q79B70_PSEST |
| 248_plasmid_3 | merT | *Phytobacter diazotrophicus* | Pu-PT4c | 41 | MFHOKA_0030 | sp\|Q51769\|MERT_PSEFL | 99.138 | 116 | 1 | 0 | 1 | 116 | 1 | 116 | 4,95E-63 | 223 | 100 | sp\|Q51769\|MERT_PSEFL |
| 248_plasmid_AA831 | arsA | *Phytobacter diazotrophicus* | Pd-PT4 | 2 | NENPIN_0102 | BAC0030\|arsA\|sp\|P52145\|ARSA2_ECOLX | 99.142 | 583 | 5 | 0 | 1 | 583 | 1 | 583 | 0 | 1181 | 100 | BAC0030\|arsA\|sp\|P52145\|ARSA2_ECOLX |
| 248_plasmid_AA831 | arsB | *Phytobacter diazotrophicus* | Pd-PT4 | 2 | NENPIN_0103 | BAC0576\|arsB\|sp\|P52146\|ARSB2_ECOLX | 99.534 | 429 | 2 | 0 | 1 | 429 | 1 | 429 | 0 | 822 | 100 | BAC0576\|arsB\|sp\|P52146\|ARSB2_ECOLX |
| 248_plasmid_AA831 | arsC | *Phytobacter diazotrophicus* | Pd-PT4 | 2 | NENPIN_0104 | BAC0583\|arsC\|sp\|P52147\|ARSC2_ECOLX | 99.291 | 141 | 1 | 0 | 1 | 141 | 1 | 141 | 1.43e-102 | 285 | 100 | BAC0583\|arsC\|sp\|P52147\|ARSC2_ECOLX |
| 248_plasmid_AA831 | arsD | *Phytobacter diazotrophicus* | Pd-PT4 | 2 | NENPIN_0101 | BAC0587\|arsD\|sp\|P52148\|ARSD2_ECOLX | 98.333 | 120 | 2 | 0 | 1 | 120 | 1 | 120 | 1,76E-71 | 245 | 100 | BAC0587\|arsD\|sp\|P52148\|ARSD2_ECOLX |
| 248_plasmid_AA831 | arsR | *Phytobacter diazotrophicus* | Pd-PT4 | 2 | NENPIN_0100 | BAC0591\|arsR\|sp\|P52144\|ARSR2_ECOLX | 100 | 117 | 0 | 0 | 1 | 117 | 1 | 117 | 2.09e-84 | 237 | 100 | BAC0591\|arsR\|sp\|P52144\|ARSR2_ECOLX |
| 248_plasmid_AA831 | merA | *Phytobacter diazotrophicus* | Pd-PT4 | 2 | NENPIN_0040 | sp\|Q51772\|MERA_PSEFL | 99.635 | 548 | 2 | 0 | 1 | 548 | 1 | 548 | 0 | 1105 | 100 | sp\|Q51772\|MERA_PSEFL |
| 248_plasmid_AA831 | merA | *Phytobacter diazotrophicus* | Pd-PT4 | 2 | NENPIN_0050 | sp\|Q51772\|MERA_PSEFL | 99.635 | 548 | 2 | 0 | 1 | 548 | 1 | 548 | 0 | 1105 | 100 | sp\|Q51772\|MERA_PSEFL |
| 248_plasmid_AA831 | merD | *Phytobacter diazotrophicus* | Pd-PT4 | 2 | NENPIN_0041 | BAC0666\|merD\|tr\|O66018\|O66018_PSEST | 98.347 | 121 | 2 | 0 | 1 | 121 | 1 | 121 | 8.27e-83 | 233 | 100 | BAC0666\|merD\|tr\|O66018\|O66018_PSEST |
| 248_plasmid_AA831 | merD | *Phytobacter diazotrophicus* | Pd-PT4 | 2 | NENPIN_0049 | BAC0666\|merD\|tr\|O66018\|O66018_PSEST | 98.347 | 121 | 2 | 0 | 1 | 121 | 1 | 121 | 8.27e-83 | 233 | 100 | BAC0666\|merD\|tr\|O66018\|O66018_PSEST |
| 248_plasmid_AA831 | merE | *Phytobacter diazotrophicus* | Pd-PT4 | 2 | NENPIN_0042 | BAC0672\|merE\|tr\|Q79BE4\|Q79BE4_PSEST | 100 | 78 | 0 | 0 | 1 | 78 | 1 | 78 | 3,10E-38 | 157 | 100 | BAC0672\|merE\|tr\|Q79BE4\|Q79BE4_PSEST |
| 248_plasmid_AA831 | merE | *Phytobacter diazotrophicus* | Pd-PT4 | 2 | NENPIN_0048 | BAC0672\|merE\|tr\|Q79BE4\|Q79BE4_PSEST | 100 | 78 | 0 | 0 | 1 | 78 | 1 | 78 | 3,10E-38 | 157 | 100 | BAC0672\|merE\|tr\|Q79BE4\|Q79BE4_PSEST |
| 248_plasmid_AA831 | merF | *Phytobacter diazotrophicus* | Pd-PT4 | 2 | NENPIN_0039 | BAC0228\|merF\|tr\|Q2QCN0\|Q2QCN0_9PSED | 100 | 81 | 0 | 0 | 1 | 81 | 1 | 81 | 8,24E-40 | 159 | 100 | BAC0228\|merF\|tr\|Q2QCN0\|Q2QCN0_9PSED |
| 248_plasmid_AA831 | merF | *Phytobacter diazotrophicus* | Pd-PT4 | 2 | NENPIN_0051 | BAC0228\|merF\|tr\|Q2QCN0\|Q2QCN0_9PSED | 100 | 81 | 0 | 0 | 1 | 81 | 1 | 81 | 8,24E-40 | 159 | 100 | BAC0228\|merF\|tr\|Q2QCN0\|Q2QCN0_9PSED |
| 248_plasmid_AA831 | merP | *Phytobacter diazotrophicus* | Pd-PT4 | 2 | NENPIN_0038 | sp\|Q51770\|MERP_PSEFL | 100 | 91 | 0 | 0 | 1 | 91 | 1 | 91 | 4.01e-62 | 179 | 100 | sp\|Q51770\|MERP_PSEFL |
| 248_plasmid_AA831 | merP | *Phytobacter diazotrophicus* | Pd-PT4 | 2 | NENPIN_0052 | sp\|Q51770\|MERP_PSEFL | 100 | 91 | 0 | 0 | 1 | 91 | 1 | 91 | 4.01e-62 | 179 | 100 | sp\|Q51770\|MERP_PSEFL |
| 248_plasmid_AA831 | merR2 | *Phytobacter diazotrophicus* | Pd-PT4 | 2 | NENPIN_0036 | BAC0688\|merR2\|tr\|Q79B70\|Q79B70_PSEST | 94.444 | 144 | 8 | 0 | 1 | 144 | 1 | 144 | 1,18E-85 | 283 | 100 | BAC0688\|merR2\|tr\|Q79B70\|Q79B70_PSEST |
| 248_plasmid_AA831 | merR2 | *Phytobacter diazotrophicus* | Pd-PT4 | 2 | NENPIN_0054 | BAC0688\|merR2\|tr\|Q79B70\|Q79B70_PSEST | 94.444 | 144 | 8 | 0 | 1 | 144 | 1 | 144 | 1,18E-85 | 283 | 100 | BAC0688\|merR2\|tr\|Q79B70\|Q79B70_PSEST |
| 248_plasmid_AA831 | merT | *Phytobacter diazotrophicus* | Pd-PT4 | 2 | NENPIN_0037 | sp\|Q51769\|MERT_PSEFL | 99.138 | 116 | 1 | 0 | 1 | 116 | 1 | 116 | 4,95E-63 | 223 | 100 | sp\|Q51769\|MERT_PSEFL |
| 248_plasmid_AA831 | merT | *Phytobacter diazotrophicus* | Pd-PT4 | 2 | NENPIN_0053 | sp\|Q51769\|MERT_PSEFL | 99.138 | 116 | 1 | 0 | 1 | 116 | 1 | 116 | 4,95E-63 | 223 | 100 | sp\|Q51769\|MERT_PSEFL |
| 248_plasmid_AA831 | pcoA | *Phytobacter diazotrophicus* | Pd-PT4 | 2 | NENPIN_0119 | BAC0303\|pcoA\|sp\|Q47452\|PCOA_ECOLX | 100 | 605 | 0 | 0 | 1 | 605 | 1 | 605 | 0 | 1255 | 100 | BAC0303\|pcoA\|sp\|Q47452\|PCOA_ECOLX |
| 248_plasmid_AA831 | pcoB | *Phytobacter diazotrophicus* | Pd-PT4 | 2 | NENPIN_0118 | BAC0304\|pcoB\|sp\|Q47453\|PCOB_ECOLX | 100 | 296 | 0 | 0 | 3 | 298 | 1 | 296 | 0 | 609 | 99 | BAC0304\|pcoB\|sp\|Q47453\|PCOB_ECOLX |
| 248_plasmid_AA831 | pcoC | *Phytobacter diazotrophicus* | Pd-PT4 | 2 | NENPIN_0117 | BAC0305\|pcoC\|sp\|Q47454\|PCOC_ECOLX | 100 | 126 | 0 | 0 | 1 | 126 | 1 | 126 | 1,04E-75 | 256 | 100 | BAC0305\|pcoC\|sp\|Q47454\|PCOC_ECOLX |
| 248_plasmid_AA831 | pcoD | *Phytobacter diazotrophicus* | Pd-PT4 | 2 | NENPIN_0116 | BAC0306\|pcoD\|sp\|Q47455\|PCOD_ECOLX | 99.676 | 309 | 1 | 0 | 1 | 309 | 1 | 309 | 0 | 611 | 100 | BAC0306\|pcoD\|sp\|Q47455\|PCOD_ECOLX |
| 248_plasmid_AA831 | pcoE | *Phytobacter diazotrophicus* | Pd-PT4 | 2 | NENPIN_0113 | BAC0307\|pcoE\|sp\|Q47459\|PCOE_ECOLX | 90.972 | 144 | 13 | 0 | 1 | 144 | 1 | 144 | 1.94e-83 | 237 | 100 | BAC0307\|pcoE\|sp\|Q47459\|PCOE_ECOLX |
| 248_plasmid_AA831 | pcoR | *Phytobacter diazotrophicus* | Pd-PT4 | 2 | NENPIN_0115 | BAC0308\|pcoR\|sp\|Q47456\|PCOR_ECOLX | 99.558 | 226 | 1 | 0 | 1 | 226 | 1 | 226 | 4.31e-167 | 455 | 100 | BAC0308\|pcoR\|sp\|Q47456\|PCOR_ECOLX |
| 248_plasmid_AA831 | pcoS | *Phytobacter diazotrophicus* | Pd-PT4 | 2 | NENPIN_0114 | BAC0309\|pcoS\|sp\|Q47457\|PCOS_ECOLX | 98.712 | 466 | 6 | 0 | 1 | 466 | 1 | 466 | 0 | 945 | 100 | BAC0309\|pcoS\|sp\|Q47457\|PCOS_ECOLX |

| | | | | | | | | | | | | | | | | | | |
|---|---|---|---|---|---|---|---|---|---|---|---|---|---|---|---|---|---|---|
| 248_plasmid_AA831 | silA | *Phytobacter diazotrophicus* | Pd-PT4 | 2 | NENPIN_0126 | BAC0341\|silA\|sp\|Q9ZHC9\|SILA_SALTM | 99.141 | 1048 | 9 | 0 | 1 | 1048 | 1 | 1048 | 0 | 2103 | 100 | BAC0341\|silA\|sp\|Q9ZHC9\|SILA_SALTM |
| 248_plasmid_AA831 | silB | *Phytobacter diazotrophicus* | Pd-PT4 | 2 | NENPIN_0127 | BAC0342\|silB\|sp\|Q9ZHD0\|SILB_SALTM | 96.047 | 430 | 17 | 0 | 1 | 430 | 1 | 430 | 0 | 857 | 100 | BAC0342\|silB\|sp\|Q9ZHD0\|SILB_SALTM |
| 248_plasmid_AA831 | silC | *Phytobacter diazotrophicus* | Pd-PT4 | 2 | NENPIN_0129 | BAC0343\|silC\|sp\|Q9ZHD2\|SILC_SALTM | 96.746 | 461 | 15 | 0 | 1 | 461 | 1 | 461 | 0 | 908 | 100 | BAC0343\|silC\|sp\|Q9ZHD2\|SILC_SALTM |
| 248_plasmid_AA831 | silE | *Phytobacter diazotrophicus* | Pd-PT4 | 2 | NENPIN_0132 | BAC0344\|silE\|sp\|Q9Z4N3\|SILE_SALTM | 81.119 | 143 | 27 | 0 | 1 | 143 | 1 | 143 | 3.52e-85 | 241 | 100 | BAC0344\|silE\|sp\|Q9Z4N3\|SILE_SALTM |
| 248_plasmid_AA831 | silF | *Phytobacter diazotrophicus* | Pd-PT4 | 2 | NENPIN_0128 | tr\|R4WBT7\|R4WBT7_KLEPN | 97.436 | 117 | 3 | 0 | 1 | 117 | 1 | 117 | 1.37e-82 | 232 | 100 | tr\|R4WBT7\|R4WBT7_KLEPN |
| 248_plasmid_AA831 | silP | *Phytobacter diazotrophicus* | Pd-PT4 | 2 | NENPIN_0124 | BAC0346\|silP\|sp\|Q9ZHC7\|SILP_SALTM | 98.403 | 814 | 12 | 1 | 1 | 813 | 11 | 824 | 0 | 1629 | 100 | BAC0346\|silP\|sp\|Q9ZHC7\|SILP_SALTM |
| 248_plasmid_AA831 | silR | *Phytobacter diazotrophicus* | Pd-PT4 | 2 | NENPIN_0130 | BAC0347\|silR\|sp\|Q9ZHD3\|SILR_SALTM | 92.982 | 228 | 14 | 2 | 1 | 226 | 1 | 228 | 1,07E-136 | 419 | 100 | BAC0347\|silR\|sp\|Q9ZHD3\|SILR_SALTM |
| 248_plasmid_AA831 | silS | *Phytobacter diazotrophicus* | Pd-PT4 | 2 | NENPIN_0131 | BAC0348\|silS\|sp\|Q9ZHD4\|SILS_SALTM | 91.498 | 494 | 38 | 3 | 1 | 490 | 1 | 494 | 0 | 907 | 99 | BAC0348\|silS\|sp\|Q9ZHD4\|SILS_SALTM |
| 290_plasmid_0 | arsA | *Phytobacter diazotrophicus* | Pd-PT3 | 2 | PKCLCA_0014 | BAC0030\|arsA\|sp\|P52145\|ARSA2_ECOLX | 98.971 | 583 | 6 | 0 | 1 | 583 | 1 | 583 | 0 | 1177 | 100 | BAC0030\|arsA\|sp\|P52145\|ARSA2_ECOLX |
| 290_plasmid_0 | arsB | *Phytobacter diazotrophicus* | Pd-PT3 | 2 | PKCLCA_0013 | BAC0576\|arsB\|sp\|P52146\|ARSB2_ECOLX | 99.534 | 429 | 2 | 0 | 1 | 429 | 1 | 429 | 0 | 822 | 100 | BAC0576\|arsB\|sp\|P52146\|ARSB2_ECOLX |
| 290_plasmid_0 | arsB | *Phytobacter diazotrophicus* | Pd-PT3 | 2 | PKCLCA_0112 | BAC0577\|arsB\|sp\|P74985\|ARSB_YEREN | 90.676 | 429 | 40 | 0 | 27 | 455 | 1 | 429 | 0 | 762 | 94 | BAC0577\|arsB\|sp\|P74985\|ARSB_YEREN |
| 290_plasmid_0 | arsC | *Phytobacter diazotrophicus* | Pd-PT3 | 2 | PKCLCA_0004 | BAC0583\|arsC\|sp\|P52147\|ARSC2_ECOLX | 99.291 | 141 | 1 | 0 | 1 | 141 | 1 | 141 | 1.43e-102 | 285 | 100 | BAC0583\|arsC\|sp\|P52147\|ARSC2_ECOLX |
| 290_plasmid_0 | arsC | *Phytobacter diazotrophicus* | Pd-PT3 | 2 | PKCLCA_0111 | BAC0584\|arsC\|sp\|O50595\|ARSC_ACIMA | 85.106 | 141 | 21 | 0 | 1 | 141 | 1 | 141 | 2.38e-93 | 261 | 100 | BAC0584\|arsC\|sp\|O50595\|ARSC_ACIMA |
| 290_plasmid_0 | arsD | *Phytobacter diazotrophicus* | Pd-PT3 | 2 | PKCLCA_0015 | BAC0587\|arsD\|sp\|P52148\|ARSD2_ECOLX | 98.333 | 120 | 2 | 0 | 1 | 120 | 1 | 120 | 1,76E-71 | 245 | 100 | BAC0587\|arsD\|sp\|P52148\|ARSD2_ECOLX |
| 290_plasmid_0 | arsH | *Phytobacter diazotrophicus* | Pd-PT3 | 2 | PKCLCA_0114 | BAC0034\|arsH\|tr\|E8PS81\|E8PS81_YERPE | 91.379 | 232 | 20 | 0 | 1 | 232 | 1 | 232 | 6.52e-163 | 445 | 100 | BAC0034\|arsH\|tr\|E8PS81\|E8PS81_YERPE |
| 290_plasmid_0 | arsR | *Phytobacter diazotrophicus* | Pd-PT3 | 2 | PKCLCA_0016 | BAC0591\|arsR\|sp\|P52144\|ARSR2_ECOLX | 100 | 117 | 0 | 0 | 1 | 117 | 1 | 117 | 2.09e-84 | 237 | 100 | BAC0591\|arsR\|sp\|P52144\|ARSR2_ECOLX |
| 290_plasmid_0 | arsR | *Phytobacter diazotrophicus* | Pd-PT3 | 2 | PKCLCA_0113 | BAC0588\|arsR\|tr\|P74986\|P74986_YEREN | 83.168 | 101 | 16 | 1 | 1 | 100 | 1 | 101 | 2.19e-60 | 176 | 94 | BAC0588\|arsR\|tr\|P74986\|P74986_YEREN |
| 290_plasmid_0 | merA | *Phytobacter diazotrophicus* | Pd-PT3 | 2 | PKCLCA_0127 | sp\|Q51772\|MERA_PSEFL | 99.635 | 548 | 2 | 0 | 1 | 548 | 1 | 548 | 0 | 1105 | 100 | sp\|Q51772\|MERA_PSEFL |
| 290_plasmid_0 | merD | *Phytobacter diazotrophicus* | Pd-PT3 | 2 | PKCLCA_0128 | BAC0666\|merD\|tr\|O66018\|O66018_PSEST | 98.347 | 121 | 2 | 0 | 1 | 121 | 1 | 121 | 8.27e-83 | 233 | 100 | BAC0666\|merD\|tr\|O66018\|O66018_PSEST |
| 290_plasmid_0 | merE | *Phytobacter diazotrophicus* | Pd-PT3 | 2 | PKCLCA_0129 | BAC0672\|merE\|tr\|Q79BE4\|Q79BE4_PSEST | 98.718 | 78 | 1 | 0 | 1 | 78 | 1 | 78 | 2.82e-53 | 155 | 100 | BAC0672\|merE\|tr\|Q79BE4\|Q79BE4_PSEST |
| 290_plasmid_0 | merF | *Phytobacter diazotrophicus* | Pd-PT3 | 2 | PKCLCA_0126 | BAC0228\|merF\|tr\|Q2QCN0\|Q2QCN0_9PSED | 100 | 81 | 0 | 0 | 1 | 81 | 1 | 81 | 8,24E-40 | 159 | 100 | BAC0228\|merF\|tr\|Q2QCN0\|Q2QCN0_9PSED |
| 290_plasmid_0 | merP | *Phytobacter diazotrophicus* | Pd-PT3 | 2 | PKCLCA_0125 | sp\|Q51770\|MERP_PSEFL | 100 | 91 | 0 | 0 | 1 | 91 | 1 | 91 | 4.01e-62 | 179 | 100 | sp\|Q51770\|MERP_PSEFL |
| 290_plasmid_0 | merR2 | *Phytobacter diazotrophicus* | Pd-PT3 | 2 | PKCLCA_0123 | BAC0688\|merR2\|tr\|Q79B70\|Q79B70_PSEST | 94.444 | 144 | 8 | 0 | 1 | 144 | 1 | 144 | 1,18E-85 | 283 | 100 | BAC0688\|merR2\|tr\|Q79B70\|Q79B70_PSEST |
| 290_plasmid_0 | merT | *Phytobacter diazotrophicus* | Pd-PT3 | 2 | PKCLCA_0124 | sp\|Q51769\|MERT_PSEFL | 99.138 | 116 | 1 | 0 | 1 | 116 | 1 | 116 | 4,95E-63 | 223 | 100 | sp\|Q51769\|MERT_PSEFL |
| 290_plasmid_0 | pcoA | *Phytobacter diazotrophicus* | Pd-PT3 | 2 | PKCLCA_0095 | BAC0303\|pcoA\|sp\|Q47452\|PCOA_ECOLX | 100 | 605 | 0 | 0 | 1 | 605 | 1 | 605 | 0 | 1255 | 100 | BAC0303\|pcoA\|sp\|Q47452\|PCOA_ECOLX |
| 290_plasmid_0 | pcoB | *Phytobacter diazotrophicus* | Pd-PT3 | 2 | PKCLCA_0096 | BAC0304\|pcoB\|sp\|Q47453\|PCOB_ECOLX | 99.662 | 296 | 1 | 0 | 3 | 298 | 1 | 296 | 0 | 608 | 99 | BAC0304\|pcoB\|sp\|Q47453\|PCOB_ECOLX |
| 290_plasmid_0 | pcoC | *Phytobacter diazotrophicus* | Pd-PT3 | 2 | PKCLCA_0097 | BAC0305\|pcoC\|sp\|Q47454\|PCOC_ECOLX | 100 | 126 | 0 | 0 | 1 | 126 | 1 | 126 | 1,04E-75 | 256 | 100 | BAC0305\|pcoC\|sp\|Q47454\|PCOC_ECOLX |
| 290_plasmid_0 | pcoD | *Phytobacter diazotrophicus* | Pd-PT3 | 2 | PKCLCA_0098 | BAC0306\|pcoD\|sp\|Q47455\|PCOD_ECOLX | 100 | 309 | 0 | 0 | 1 | 309 | 1 | 309 | 0 | 612 | 100 | BAC0306\|pcoD\|sp\|Q47455\|PCOD_ECOLX |
| 290_plasmid_0 | pcoE | *Phytobacter diazotrophicus* | Pd-PT3 | 2 | PKCLCA_0101 | BAC0307\|pcoE\|sp\|Q47459\|PCOE_ECOLX | 90.972 | 144 | 13 | 0 | 1 | 144 | 1 | 144 | 1.94e-83 | 237 | 100 | BAC0307\|pcoE\|sp\|Q47459\|PCOE_ECOLX |
| 290_plasmid_0 | pcoR | *Phytobacter diazotrophicus* | Pd-PT3 | 2 | PKCLCA_0099 | BAC0308\|pcoR\|sp\|Q47456\|PCOR_ECOLX | 100 | 226 | 0 | 0 | 1 | 226 | 1 | 226 | 6,75E-153 | 457 | 100 | BAC0308\|pcoR\|sp\|Q47456\|PCOR_ECOLX |
| 290_plasmid_0 | pcoS | *Phytobacter diazotrophicus* | Pd-PT3 | 2 | PKCLCA_0100 | BAC0309\|pcoS\|sp\|Q47457\|PCOS_ECOLX | 98.712 | 466 | 6 | 0 | 1 | 466 | 1 | 466 | 0 | 945 | 100 | BAC0309\|pcoS\|sp\|Q47457\|PCOS_ECOLX |
| 290_plasmid_0 | silA | *Phytobacter diazotrophicus* | Pd-PT3 | 2 | PKCLCA_0087 | BAC0341\|silA\|sp\|Q9ZHC9\|SILA_SALTM | 99.141 | 1048 | 9 | 0 | 1 | 1048 | 1 | 1048 | 0 | 2103 | 100 | BAC0341\|silA\|sp\|Q9ZHC9\|SILA_SALTM |
| 290_plasmid_0 | silB | *Phytobacter diazotrophicus* | Pd-PT3 | 2 | PKCLCA_0086 | BAC0342\|silB\|sp\|Q9ZHD0\|SILB_SALTM | 96.047 | 430 | 17 | 0 | 1 | 430 | 1 | 430 | 0 | 857 | 100 | BAC0342\|silB\|sp\|Q9ZHD0\|SILB_SALTM |
| 290_plasmid_0 | silC | *Phytobacter diazotrophicus* | Pd-PT3 | 2 | PKCLCA_0084 | BAC0343\|silC\|sp\|Q9ZHD2\|SILC_SALTM | 96.529 | 461 | 16 | 0 | 102 | 562 | 1 | 461 | 0 | 906 | 82 | BAC0343\|silC\|sp\|Q9ZHD2\|SILC_SALTM |
| 290_plasmid_0 | silE | *Phytobacter diazotrophicus* | Pd-PT3 | 2 | PKCLCA_0081 | BAC0344\|silE\|sp\|Q9Z4N3\|SILE_SALTM | 85.315 | 143 | 21 | 0 | 1 | 143 | 1 | 143 | 1,68E-72 | 249 | 100 | BAC0344\|silE\|sp\|Q9Z4N3\|SILE_SALTM |
| 290_plasmid_0 | silF | *Phytobacter diazotrophicus* | Pd-PT3 | 2 | PKCLCA_0085 | tr\|R4WBT7\|R4WBT7_KLEPN | 97.436 | 117 | 3 | 0 | 1 | 117 | 1 | 117 | 1.37e-82 | 232 | 100 | tr\|R4WBT7\|R4WBT7_KLEPN |
| 290_plasmid_0 | silP | *Phytobacter diazotrophicus* | Pd-PT3 | 2 | PKCLCA_0090 | BAC0346\|silP\|sp\|Q9ZHC7\|SILP_SALTM | 97.052 | 814 | 23 | 1 | 1 | 813 | 11 | 824 | 0 | 1610 | 100 | BAC0346\|silP\|sp\|Q9ZHC7\|SILP_SALTM |
| 290_plasmid_0 | silR | *Phytobacter diazotrophicus* | Pd-PT3 | 2 | PKCLCA_0083 | BAC0347\|silR\|sp\|Q9ZHD3\|SILR_SALTM | 92.021 | 188 | 13 | 2 | 1 | 186 | 41 | 228 | 3,79E-106 | 340 | 100 | BAC0347\|silR\|sp\|Q9ZHD3\|SILR_SALTM |
| 290_plasmid_0 | silS | *Phytobacter diazotrophicus* | Pd-PT3 | 2 | PKCLCA_0082 | BAC0348\|silS\|sp\|Q9ZHD4\|SILS_SALTM | 92.915 | 494 | 31 | 3 | 1 | 490 | 1 | 494 | 0 | 923 | 99 | BAC0348\|silS\|sp\|Q9ZHD4\|SILS_SALTM |
| 290_chromosome | acrA | *Phytobacter diazotrophicus* | Pd-PT3 | | GGADNJ_03127 | BAC0005\|acrA\|sp\|P0AE06\|ACRA_ECOLI | 84.171 | 398 | 62 | 1 | 1 | 398 | 1 | 397 | 0 | 642 | 100 | BAC0005\|acrA\|sp\|P0AE06\|ACRA_ECOLI |
| 290_chromosome | acrB | *Phytobacter diazotrophicus* | Pd-PT3 | | GGADNJ_03126 | BAC0006\|acrB\|sp\|P31224\|ACRB_ECOLI | 89.323 | 1049 | 112 | 0 | 1 | 1049 | 1 | 1049 | 0 | 1910 | 100 | BAC0006\|acrB\|sp\|P31224\|ACRB_ECOLI |
| 290_chromosome | acrD | *Phytobacter diazotrophicus* | Pd-PT3 | | GGADNJ_04674 | BAC0563\|acrD\|tr\|Q8ZN77\|Q8ZN77_SALTY | 90.821 | 1035 | 95 | 0 | 1 | 1035 | 1 | 1035 | 0 | 1949 | 99 | BAC0563\|acrD\|tr\|Q8ZN77\|Q8ZN77_SALTY |
| 290_chromosome | actP/yjcG | *Phytobacter diazotrophicus* | Pd-PT3 | | GGADNJ_04607 | BAC0564\|actP/yjcG\|sp\|P32705\|ACTP_ECOL | 90.71 | 549 | 51 | 0 | 1 | 549 | 1 | 549 | 0 | 1009 | 100 | BAC0564\|actP/yjcG\|sp\|P32705\|ACTP_ECOLI |
| 290_chromosome | arsB | *Phytobacter diazotrophicus* | Pd-PT3 | | GGADNJ_05244 | BAC0578\|arsB\|tr\|O50594\|O50594_ACIMU | 95.571 | 429 | 19 | 0 | 1 | 429 | 1 | 429 | 0 | 793 | 100 | BAC0578\|arsB\|tr\|O50594\|O50594_ACIMU |
| 290_chromosome | arsC | *Phytobacter diazotrophicus* | Pd-PT3 | | GGADNJ_00139 | BAC0584\|arsC\|sp\|O50595\|ARSC_ACIMA | 94.326 | 141 | 8 | 0 | 1 | 141 | 1 | 141 | 6,54E-83 | 275 | 100 | BAC0584\|arsC\|sp\|O50595\|ARSC_ACIMA |
| 290_chromosome | arsR | *Phytobacter diazotrophicus* | Pd-PT3 | | GGADNJ_05243 | BAC0589\|arsR\|sp\|P15905\|ARSR1_ECOLX | 88.793 | 116 | 13 | 0 | 1 | 116 | 2 | 117 | 9.42e-76 | 215 | 100 | BAC0589\|arsR\|sp\|P15905\|ARSR1_ECOLX |
| 290_chromosome | baeR | *Phytobacter diazotrophicus* | Pd-PT3 | | GGADNJ_04937 | BAC0039\|baeR\|sp\|P69228\|BAER_ECOLI | 93.75 | 240 | 15 | 0 | 1 | 240 | 1 | 240 | 6,00E-154 | 461 | 100 | BAC0039\|baeR\|sp\|P69228\|BAER_ECOLI |
| 290_chromosome | bcr | *Phytobacter diazotrophicus* | Pd-PT3 | | GGADNJ_05026 | BAC0041\|bcr\|sp\|P28246\|BCR_ECOLI | 85.859 | 396 | 56 | 0 | 1 | 396 | 1 | 396 | 0 | 662 | 99 | BAC0041\|bcr\|sp\|P28246\|BCR_ECOLI |
| 290_chromosome | copA | *Phytobacter diazotrophicus* | Pd-PT3 | | GGADNJ_03148 | BAC0725\|copA\|sp\|Q59385\|COPA_ECOLI | 85.132 | 834 | 123 | 1 | 1 | 833 | 1 | 834 | 0 | 1392 | 100 | BAC0725\|copA\|sp\|Q59385\|COPA_ECOLI |
| 290_chromosome | corA | *Phytobacter diazotrophicus* | Pd-PT3 | | GGADNJ_00603 | BAC0641\|corA\|sp\|P0A2R8\|CORA_SALTY | 95.253 | 316 | 15 | 0 | 1 | 316 | 1 | 316 | 0 | 616 | 100 | BAC0641\|corA\|sp\|P0A2R8\|CORA_SALTY |
| 290_chromosome | corC | *Phytobacter diazotrophicus* | Pd-PT3 | | GGADNJ_02023 | BAC0088\|corC\|sp\|P0A2L3\|CORC_SALTY | 93.836 | 292 | 17 | 1 | 1 | 291 | 1 | 292 | 0 | 529 | 100 | BAC0088\|corC\|sp\|P0A2L3\|CORC_SALTY |
| 290_chromosome | corD | *Phytobacter diazotrophicus* | Pd-PT3 | | GGADNJ_04114 | BAC0644\|corD\|sp\|Q56017\|APAG_SALTY | 85.6 | 125 | 18 | 0 | 1 | 125 | 1 | 125 | 1,25E-61 | 221 | 100 | BAC0644\|corD\|sp\|Q56017\|APAG_SALTY |
| 290_chromosome | cpxA | *Phytobacter diazotrophicus* | Pd-PT3 | | GGADNJ_02679 | BAC0532\|cpxA\|tr\|C4WZK5\|C4WZK5_KLEPN | 94.53 | 457 | 25 | 0 | 1 | 457 | 1 | 457 | 0 | 822 | 100 | BAC0532\|cpxA\|tr\|C4WZK5\|C4WZK5_KLEPN |
| 290_chromosome | cpxR | *Phytobacter diazotrophicus* | Pd-PT3 | | GGADNJ_02678 | BAC0533\|cpxR\|tr\|C4WZK6\|C4WZK6_KLEPN | 96.121 | 232 | 9 | 0 | 1 | 232 | 1 | 232 | 4.62e-155 | 425 | 100 | BAC0533\|cpxR\|tr\|C4WZK6\|C4WZK6_KLEPN |
| 290_chromosome | cueR/ybbI | *Phytobacter diazotrophicus* | Pd-PT3 | | GGADNJ_03149 | BAC0105\|cueR/ybbI\|sp\|P0A9G4\|CUER_ECO | 84.328 | 134 | 21 | 0 | 1 | 134 | 1 | 134 | 2.71e-86 | 243 | 97 | BAC0105\|cueR/ybbI\|sp\|P0A9G4\|CUER_ECOL |
| 290_chromosome | cutA | *Phytobacter diazotrophicus* | Pd-PT3 | | GGADNJ_00111 | BAC0113\|cutA\|sp\|P69488\|CUTA_ECOLI | 80.392 | 102 | 20 | 0 | 6 | 107 | 11 | 112 | 8.94e-61 | 177 | 95 | BAC0113\|cutA\|sp\|P69488\|CUTA_ECOLI |
| 290_chromosome | cutE/lnt | *Phytobacter diazotrophicus* | Pd-PT3 | | GGADNJ_02024 | BAC0115\|cutE/lnt\|sp\|P23930\|LNT_ECOLI | 82.812 | 512 | 88 | 0 | 1 | 512 | 1 | 512 | 0 | 878 | 100 | BAC0115\|cutE/lnt\|sp\|P23930\|LNT_ECOLI |
| 290_chromosome | dsbA | *Phytobacter diazotrophicus* | Pd-PT3 | | GGADNJ_02735 | BAC0136\|dsbA\|sp\|P0AEG4\|DSBA_ECOLI | 80.769 | 208 | 39 | 1 | 1 | 207 | 1 | 208 | 3,51E-114 | 360 | 100 | BAC0136\|dsbA\|sp\|P0AEG4\|DSBA_ECOLI |
| 290_chromosome | dsbB | *Phytobacter diazotrophicus* | Pd-PT3 | | GGADNJ_02492 | BAC0137\|dsbB\|sp\|P0A6M2\|DSBB_ECOLI | 82.386 | 176 | 31 | 0 | 1 | 176 | 1 | 176 | 6,46E-97 | 311 | 100 | BAC0137\|dsbB\|sp\|P0A6M2\|DSBB_ECOLI |
| 290_chromosome | dsbC | *Phytobacter diazotrophicus* | Pd-PT3 | | GGADNJ_02129 | BAC0138\|dsbC\|sp\|P0AEG6\|DSBC_ECOLI | 81.435 | 237 | 43 | 1 | 1 | 237 | 1 | 236 | 3,10E-132 | 408 | 100 | BAC0138\|dsbC\|sp\|P0AEG6\|DSBC_ECOLI |
| 290_chromosome | emmdR | *Phytobacter diazotrophicus* | Pd-PT3 | | GGADNJ_01184 | BAC0146\|emmdR\|tr\|D5CJ69\|D5CJ69_ENTC | 89.542 | 459 | 48 | 0 | 1 | 459 | 1 | 459 | 0 | 825 | 99 | BAC0146\|emmdR\|tr\|D5CJ69\|D5CJ69_ENTCC |
| 290_chromosome | emrA | *Phytobacter diazotrophicus* | Pd-PT3 | | GGADNJ_01118 | BAC0147\|emrA\|sp\|P27303\|EMRA_ECOLI | 83.077 | 390 | 66 | 0 | 1 | 390 | 1 | 390 | 0 | 659 | 100 | BAC0147\|emrA\|sp\|P27303\|EMRA_ECOLI |
| 290_chromosome | emrB | *Phytobacter diazotrophicus* | Pd-PT3 | | GGADNJ_01119 | BAC0148\|emrB\|sp\|P0AEJ0\|EMRB_ECOLI | 94.024 | 502 | 30 | 0 | 1 | 502 | 1 | 502 | 0 | 939 | 98 | BAC0148\|emrB\|sp\|P0AEJ0\|EMRB_ECOLI |
| 290_chromosome | emrD | *Phytobacter diazotrophicus* | Pd-PT3 | | GGADNJ_03018 | BAC0149\|emrD\|sp\|P31442\|EMRD_ECOLI | 82.188 | 393 | 69 | 1 | 1 | 393 | 1 | 392 | 0 | 567 | 95 | BAC0149\|emrD\|sp\|P31442\|EMRD_ECOLI |
| 290_chromosome | emrR | *Phytobacter diazotrophicus* | Pd-PT3 | | GGADNJ_01117 | BAC0559\|emrR\|sp\|P0ACR9\|MPRA_ECOLI | 90.857 | 175 | 16 | 0 | 1 | 175 | 1 | 175 | 4.55e-121 | 334 | 99 | BAC0559\|emrR\|sp\|P0ACR9\|MPRA_ECOLI |
| 290_chromosome | fabI | *Phytobacter diazotrophicus* | Pd-PT3 | | GGADNJ_00667 | BAC0156\|fabI\|sp\|P0AEK4\|FABI_ECOLI | 93.893 | 262 | 16 | 0 | 1 | 262 | 1 | 262 | 0 | 510 | 100 | BAC0156\|fabI\|sp\|P0AEK4\|FABI_ECOLI |
| 290_chromosome | fieF/yiip | *Phytobacter diazotrophicus* | Pd-PT3 | | GGADNJ_02676 | BAC0167\|fieF/yiip\|sp\|P69380\|FIEF_ECOLI | 88.014 | 292 | 35 | 0 | 1 | 292 | 1 | 292 | 0 | 516 | 99 | BAC0167\|fieF/yiip\|sp\|P69380\|FIEF_ECOLI |
| 290_chromosome | glpF | *Phytobacter diazotrophicus* | Pd-PT3 | | GGADNJ_02663 | BAC0181\|glpF\|sp\|P0AER0\|GLPF_ECOLI | 89.362 | 282 | 29 | 1 | 1 | 282 | 1 | 281 | 0 | 515 | 100 | BAC0181\|glpF\|sp\|P0AER0\|GLPF_ECOLI |
| 290_chromosome | ibpA | *Phytobacter diazotrophicus* | Pd-PT3 | | GGADNJ_03028 | BAC0194\|ibpA\|sp\|P0C054\|IBPA_ECOLI | 94.161 | 137 | 8 | 0 | 1 | 137 | 1 | 137 | 9,34E-80 | 265 | 100 | BAC0194\|ibpA\|sp\|P0C054\|IBPA_ECOLI |
| 290_chromosome | ibpB | *Phytobacter diazotrophicus* | Pd-PT3 | | GGADNJ_03027 | BAC0195\|ibpB\|sp\|P0C058\|IBPB_ECOLI | 80.282 | 142 | 28 | 0 | 1 | 142 | 1 | 142 | 1.6e-85 | 242 | 100 | BAC0195\|ibpB\|sp\|P0C058\|IBPB_ECOLI |
| 290_chromosome | iclR | *Phytobacter diazotrophicus* | Pd-PT3 | | GGADNJ_02444 | BAC0196\|iclR\|sp\|P16528\|ICLR_ECOLI | 87.591 | 274 | 34 | 0 | 1 | 274 | 1 | 274 | 0 | 497 | 99 | BAC0196\|iclR\|sp\|P16528\|ICLR_ECOLI |
| 290_chromosome | kexD | *Phytobacter diazotrophicus* | Pd-PT3 | | GGADNJ_00369 | BAC0492\|kexD\|tr\|A6TA71\|A6TA71_KLEP7 | 86.307 | 1037 | 142 | 0 | 1 | 1037 | 1 | 1037 | 0 | 1841 | 99 | BAC0492\|kexD\|tr\|A6TA71\|A6TA71_KLEP7 |
| 290_chromosome | kpnE | *Phytobacter diazotrophicus* | Pd-PT3 | | GGADNJ_00180 | BAC0476\|kpnE\|tr\|C4X7Z3\|C4X7Z3_KLEPN | 81.667 | 120 | 22 | 0 | 1 | 120 | 1 | 120 | 1.69e-65 | 189 | 100 | BAC0476\|kpnE\|tr\|C4X7Z3\|C4X7Z3_KLEPN |
| 290_chromosome | kpnF | *Phytobacter diazotrophicus* | Pd-PT3 | | GGADNJ_00181 | BAC0477\|kpnF\|tr\|C4X7Z4\|C4X7Z4_KLEPN | 82.569 | 109 | 19 | 0 | 1 | 109 | 1 | 109 | 3.51e-62 | 180 | 100 | BAC0477\|kpnF\|tr\|C4X7Z4\|C4X7Z4_KLEPN |
| 290_chromosome | kpnO | *Phytobacter diazotrophicus* | Pd-PT3 | | GGADNJ_05048 | BAC0529\|kpnO\|tr\|C4XBC3\|C4XBC3_KLEPN | 82.4 | 375 | 54 | 3 | 1 | 373 | 1 | 365 | 0 | 609 | 100 | BAC0529\|kpnO\|tr\|C4XBC3\|C4XBC3_KLEPN |
| 290_chromosome | marA | *Phytobacter diazotrophicus* | Pd-PT3 | | GGADNJ_03949 | BAC0560\|marA\|sp\|P0ACH5\|MARA_ECOLI | 92.126 | 127 | 10 | 0 | 1 | 127 | 1 | 127 | 2,63E-71 | 245 | 100 | BAC0560\|marA\|sp\|P0ACH5\|MARA_ECOLI |
| 290_chromosome | marR | *Phytobacter diazotrophicus* | Pd-PT3 | | GGADNJ_03948 | BAC0561\|marR\|sp\|P27245\|MARR_ECOLI | 87.5 | 144 | 18 | 0 | 11 | 154 | 1 | 144 | 5,68E-79 | 266 | 94 | BAC0561\|marR\|sp\|P27245\|MARR_ECOLI |
| 290_chromosome | mdfA/cmr | *Phytobacter diazotrophicus* | Pd-PT3 | | GGADNJ_01478 | BAC0208\|mdfA/cmr\|sp\|P0AEY8\|MDFA_ECO | 86.797 | 409 | 54 | 0 | 1 | 409 | 1 | 409 | 0 | 712 | 99 | BAC0208\|mdfA/cmr\|sp\|P0AEY8\|MDFA_ECOL |
| 290_chromosome | mdtB/yegN | *Phytobacter diazotrophicus* | Pd-PT3 | | GGADNJ_04933 | BAC0211\|mdtB/yegN\|sp\|P76398\|MDTB_ECO | 90.192 | 1040 | 102 | 0 | 1 | 1040 | 1 | 1040 | 0 | 1837 | 100 | BAC0211\|mdtB/yegN\|sp\|P76398\|MDTB_ECOL |
| 290_chromosome | mdtC/yegO | *Phytobacter diazotrophicus* | Pd-PT3 | | GGADNJ_04934 | BAC0212\|mdtC/yegO\|sp\|P76399\|MDTC_ECO | 89.659 | 1025 | 106 | 0 | 1 | 1025 | 1 | 1025 | 0 | 1822 | 100 | BAC0212\|mdtC/yegO\|sp\|P76399\|MDTC_ECO |
| 290_chromosome | mdtG/yceE | *Phytobacter diazotrophicus* | Pd-PT3 | | GGADNJ_01524 | BAC0215\|mdtG/yceE\|sp\|P25744\|MDTG_ECO | 83.168 | 404 | 68 | 0 | 2 | 405 | 5 | 408 | 0 | 660 | 99 | BAC0215\|mdtG/yceE\|sp\|P25744\|MDTG_ECO |
| 290_chromosome | mdtK/ydhE | *Phytobacter diazotrophicus* | Pd-PT3 | | GGADNJ_01755 | BAC0218\|mdtK/ydhE\|sp\|P37340\|MDTK_ECO | 89.497 | 457 | 48 | 0 | 1 | 457 | 1 | 457 | 0 | 815 | 100 | BAC0218\|mdtK/ydhE\|sp\|P37340\|MDTK_ECOL |
| 290_chromosome | mgtA | *Phytobacter diazotrophicus* | Pd-PT3 | | GGADNJ_03476 | BAC0087\|mgtA\|sp\|P0ABB8\|ATMA_ECOLI | 85.017 | 901 | 132 | 1 | 1 | 901 | 1 | 898 | 0 | 1599 | 100 | BAC0087\|mgtA\|sp\|P0ABB8\|ATMA_ECOLI |
| 290_chromosome | mntH/yfeP | *Phytobacter diazotrophicus* | Pd-PT3 | | GGADNJ_03486 | BAC0251\|mntH/yfeP\|sp\|P0A769\|MNTH_ECO | 90.049 | 412 | 41 | 0 | 1 | 412 | 1 | 412 | 0 | 730 | 100 | BAC0251\|mntH/yfeP\|sp\|P0A769\|MNTH_ECOL |
| 290_chromosome | mntP/yebN | *Phytobacter diazotrophicus* | Pd-PT3 | | GGADNJ_02518 | BAC0252\|mntP/yebN\|sp\|P76264\|MNTP_ECO | 82.258 | 186 | 33 | 0 | 1 | 186 | 1 | 186 | 3.58e-113 | 315 | 99 | BAC0252\|mntP/yebN\|sp\|P76264\|MNTP_ECO |
| 290_chromosome | mntR | *Phytobacter diazotrophicus* | Pd-PT3 | | GGADNJ_00981 | BAC0253\|mntR\|sp\|P0A9F1\|MNTR_ECOLI | 89.542 | 153 | 15 | 1 | 1 | 152 | 1 | 153 | 6,73E-81 | 269 | 97 | BAC0253\|mntR\|sp\|P0A9F1\|MNTR_ECOLI |
| 290_chromosome | modA | *Phytobacter diazotrophicus* | Pd-PT3 | | GGADNJ_00923 | BAC0609\|modA\|sp\|P37329\|MODA_ECOLI | 84.314 | 255 | 40 | 0 | 1 | 255 | 1 | 255 | 1,48E-145 | 444 | 99 | BAC0609\|modA\|sp\|P37329\|MODA_ECOLI |
| 290_chromosome | modB | *Phytobacter diazotrophicus* | Pd-PT3 | | GGADNJ_00924 | BAC0610\|modB\|sp\|P0AF01\|MODB_ECOLI | 91.703 | 229 | 19 | 0 | 1 | 229 | 1 | 229 | 1.23e-140 | 388 | 100 | BAC0610\|modB\|sp\|P0AF01\|MODB_ECOLI |
| 290_chromosome | modC | *Phytobacter diazotrophicus* | Pd-PT3 | | GGADNJ_00925 | BAC0611\|modC\|sp\|P09833\|MODC_ECOLI | 85.795 | 352 | 50 | 0 | 1 | 352 | 1 | 352 | 0 | 582 | 100 | BAC0611\|modC\|sp\|P09833\|MODC_ECOLI |
| 290_chromosome | modE | *Phytobacter diazotrophicus* | Pd-PT3 | | GGADNJ_00920 | BAC0608\|modE\|sp\|P0A9G8\|MODE_ECOLI | 81.679 | 262 | 48 | 0 | 1 | 262 | 1 | 262 | 1.03e-141 | 394 | 100 | BAC0608\|modE\|sp\|P0A9G8\|MODE_ECOLI |
| 290_chromosome | ncrA | *Phytobacter diazotrophicus* | Pd-PT3 | | GGADNJ_01989 | BAC0698\|ncrA\|tr\|Q1KLR2\|Q1KLR2_SERMA | 82.407 | 432 | 76 | 0 | 1 | 432 | 1 | 432 | 0 | 718 | 100 | BAC0698\|ncrA\|tr\|Q1KLR2\|Q1KLR2_SERMA |

| | | | | | | | | | | | | | | | | | |
|---|---|---|---|---|---|---|---|---|---|---|---|---|---|---|---|---|---|
| 290_chromosome | ncrC | *Phytobacter diazotrophicus* | Pd-PT3 | GGADNJ_01987 | BAC0265\|ncrC\|tr\|D5CKG5\|D5CKG5_ENTCC | 86.649 | 382 | 43 | 2 | 1 | 382 | 1 | 374 | 0 | 683 | 99 | BAC0265\|ncrC\|tr\|D5CKG5\|D5CKG5_ENTCC |
| 290_chromosome | nfsA | *Phytobacter diazotrophicus* | Pd-PT3 | GGADNJ_01463 | BAC0540\|nfsA\|sp\|P17117\|NFSA_ECOLI | 82.083 | 240 | 43 | 0 | 1 | 240 | 1 | 240 | 1,13E-128 | 399 | 100 | BAC0540\|nfsA\|sp\|P17117\|NFSA_ECOLI |
| 290_chromosome | nikA | *Phytobacter diazotrophicus* | Pd-PT3 | GGADNJ_03832 | BAC0270\|nikA\|sp\|P33590\|NIKA_ECOLI | 81.262 | 523 | 98 | 0 | 1 | 523 | 2 | 524 | 0 | 902 | 100 | BAC0270\|nikA\|sp\|P33590\|NIKA_ECOLI |
| 290_chromosome | nikB | *Phytobacter diazotrophicus* | Pd-PT3 | GGADNJ_03831 | BAC0271\|nikB\|sp\|P33591\|NIKB_ECOLI | 83.758 | 314 | 51 | 0 | 1 | 314 | 1 | 314 | 0 | 545 | 100 | BAC0271\|nikB\|sp\|P33591\|NIKB_ECOLI |
| 290_chromosome | nikC | *Phytobacter diazotrophicus* | Pd-PT3 | GGADNJ_03830 | BAC0272\|nikC\|sp\|P0AFA9\|NIKC_ECOLI | 84.477 | 277 | 43 | 0 | 1 | 277 | 1 | 277 | 5.59e-163 | 449 | 100 | BAC0272\|nikC\|sp\|P0AFA9\|NIKC_ECOLI |
| 290_chromosome | nikR | *Phytobacter diazotrophicus* | Pd-PT3 | GGADNJ_03827 | BAC0275\|nikR\|sp\|P0A6Z6\|NIKR_ECOLI | 82.576 | 132 | 23 | 0 | 1 | 132 | 1 | 132 | 2,03E-52 | 199 | 89 | BAC0275\|nikR\|sp\|P0A6Z6\|NIKR_ECOLI |
| 290_chromosome | nirB | *Phytobacter diazotrophicus* | Pd-PT3 | GGADNJ_01988 | BAC0277\|nirB\|tr\|Q6RUG2\|Q6RUG2_KLEOX | 85.393 | 89 | 13 | 0 | 1 | 89 | 1 | 89 | 6,43E-39 | 158 | 100 | BAC0277\|nirB\|tr\|Q6RUG2\|Q6RUG2_KLEOX |
| 290_chromosome | oqxA | *Phytobacter diazotrophicus* | Pd-PT3 | GGADNJ_01250 | BAC0294\|oqxA\|tr\|Q69HW3\|Q69HW3_ECOL | 90.537 | 391 | 37 | 0 | 1 | 391 | 1 | 391 | 0 | 682 | 100 | BAC0294\|oqxA\|tr\|Q69HW3\|Q69HW3_ECOLX |
| 290_chromosome | oqxB | *Phytobacter diazotrophicus* | Pd-PT3 | GGADNJ_01249 | BAC0295\|oqxB\|tr\|Q69HW2\|Q69HW2_ECOL | 96.952 | 1050 | 32 | 0 | 1 | 1050 | 1 | 1050 | 0 | 2056 | 100 | BAC0295\|oqxB\|tr\|Q69HW2\|Q69HW2_ECOLX |
| 290_chromosome | ostA/lptD | *Phytobacter diazotrophicus* | Pd-PT3 | GGADNJ_04118 | BAC0296\|ostA/lptD\|sp\|P31554\|LPTD_ECOLI | 80.838 | 788 | 144 | 3 | 9 | 793 | 1 | 784 | 0 | 1347 | 99 | BAC0296\|ostA/lptD\|sp\|P31554\|LPTD_ECOLI |
| 290_chromosome | oxyRkp | *Phytobacter diazotrophicus* | Pd-PT3 | GGADNJ_02627 | BAC0536\|oxyRkp\|tr\|C4WZN6\|C4WZN6_KLE | 97.705 | 305 | 7 | 0 | 1 | 305 | 1 | 305 | 0 | 611 | 100 | BAC0536\|oxyRkp\|tr\|C4WZN6\|C4WZN6_KLEP |
| 290_chromosome | phoB | *Phytobacter diazotrophicus* | Pd-PT3 | GGADNJ_01602 | BAC0530\|phoB\|tr\|C4X6T6\|C4X6T6_KLEPN | 90.991 | 222 | 20 | 0 | 1 | 222 | 15 | 236 | 3,26E-136 | 417 | 99 | BAC0530\|phoB\|tr\|C4X6T6\|C4X6T6_KLEPN |
| 290_chromosome | phoR | *Phytobacter diazotrophicus* | Pd-PT3 | GGADNJ_01601 | BAC0531\|phoR\|tr\|C4X6T5\|C4X6T5_KLEPN | 81.328 | 482 | 89 | 1 | 1 | 481 | 1 | 482 | 0 | 830 | 99 | BAC0531\|phoR\|tr\|C4X6T5\|C4X6T5_KLEPN |
| 290_chromosome | pitA | *Phytobacter diazotrophicus* | Pd-PT3 | GGADNJ_03785 | BAC0312\|pitA\|sp\|P0AFJ7\|PITA_ECOLI | 86.172 | 499 | 68 | 1 | 1 | 498 | 1 | 499 | 0 | 848 | 100 | BAC0312\|pitA\|sp\|P0AFJ7\|PITA_ECOLI |
| 290_chromosome | pstA | *Phytobacter diazotrophicus* | Pd-PT3 | GGADNJ_03058 | BAC0315\|pstA\|sp\|P07654\|PSTA_ECOLI | 91.525 | 295 | 25 | 0 | 1 | 295 | 1 | 295 | 0 | 544 | 100 | BAC0315\|pstA\|sp\|P07654\|PSTA_ECOLI |
| 290_chromosome | pstB | *Phytobacter diazotrophicus* | Pd-PT3 | GGADNJ_03057 | BAC0316\|pstB\|sp\|P0AAH0\|PSTB_ECOLI | 97.276 | 257 | 7 | 0 | 1 | 257 | 1 | 257 | 0 | 526 | 100 | BAC0316\|pstB\|sp\|P0AAH0\|PSTB_ECOLI |
| 290_chromosome | pstC | *Phytobacter diazotrophicus* | Pd-PT3 | GGADNJ_03059 | BAC0317\|pstC\|sp\|P0AGH8\|PSTC_ECOLI | 94.671 | 319 | 17 | 0 | 1 | 319 | 1 | 319 | 0 | 592 | 100 | BAC0317\|pstC\|sp\|P0AGH8\|PSTC_ECOLI |
| 290_chromosome | pstS | *Phytobacter diazotrophicus* | Pd-PT3 | GGADNJ_03060 | BAC0318\|pstS\|sp\|P0AG82\|PSTS_ECOLI | 87.572 | 346 | 43 | 0 | 1 | 346 | 1 | 346 | 0 | 601 | 100 | BAC0318\|pstS\|sp\|P0AG82\|PSTS_ECOLI |
| 290_chromosome | rcnR/yohL | *Phytobacter diazotrophicus* | Pd-PT3 | GGADNJ_04756 | BAC0332\|rcnR/yohL\|sp\|P64530\|RCNR_ECO | 87.778 | 90 | 11 | 0 | 1 | 90 | 1 | 90 | 2,23E-39 | 161 | 100 | BAC0332\|rcnR/yohL\|sp\|P64530\|RCNR_ECOL |
| 290_chromosome | robA | *Phytobacter diazotrophicus* | Pd-PT3 | GGADNJ_04042 | BAC0334\|robA\|sp\|P0ACI0\|ROB_ECOLI | 82.007 | 289 | 52 | 0 | 1 | 289 | 1 | 289 | 0 | 498 | 100 | BAC0334\|robA\|sp\|P0ACI0\|ROB_ECOLI |
| 290_chromosome | rpoS | *Phytobacter diazotrophicus* | Pd-PT3 | GGADNJ_03274 | BAC0335\|rpoS\|sp\|P35540\|RPOS_SHIFL | 98.788 | 330 | 4 | 0 | 1 | 330 | 1 | 330 | 0 | 652 | 100 | BAC0335\|rpoS\|sp\|P35540\|RPOS_SHIFL |
| 290_chromosome | smdA | *Phytobacter diazotrophicus* | Pd-PT3 | GGADNJ_03096 | BAC0353\|smdA\|tr\|A7VN01\|A7VN01_SERMA | 81.261 | 587 | 110 | 0 | 1 | 587 | 1 | 587 | 0 | 953 | 100 | BAC0353\|smdA\|tr\|A7VN01\|A7VN01_SERMA |
| 290_chromosome | sodA | *Phytobacter diazotrophicus* | Pd-PT3 | GGADNJ_02683 | BAC0368\|sodA\|sp\|P00448\|SODM_ECOLI | 96.117 | 206 | 8 | 0 | 1 | 206 | 1 | 206 | 1,37E-135 | 414 | 100 | BAC0368\|sodA\|sp\|P00448\|SODM_ECOLI |
| 290_chromosome | sodB | *Phytobacter diazotrophicus* | Pd-PT3 | GGADNJ_01765 | BAC0707\|sodB\|sp\|P0AGD3\|SODF_ECOLI | 90.155 | 193 | 19 | 0 | 1 | 193 | 1 | 193 | 7,15E-118 | 365 | 100 | BAC0707\|sodB\|sp\|P0AGD3\|SODF_ECOLI |
| 290_chromosome | soxR | *Phytobacter diazotrophicus* | Pd-PT3 | GGADNJ_04597 | BAC0370\|soxR\|sp\|P0ACS2\|SOXR_ECOLI | 88.816 | 152 | 17 | 0 | 1 | 152 | 1 | 152 | 2.29e-100 | 280 | 100 | BAC0370\|soxR\|sp\|P0ACS2\|SOXR_ECOLI |
| 290_chromosome | soxS | *Phytobacter diazotrophicus* | Pd-PT3 | GGADNJ_04596 | BAC0371\|soxS\|sp\|P0A9E2\|SOXS_ECOLI | 90.476 | 105 | 10 | 0 | 1 | 105 | 1 | 105 | 3.8e-69 | 197 | 98 | BAC0371\|soxS\|sp\|P0A9E2\|SOXS_ECOLI |
| 290_chromosome | sugE | *Phytobacter diazotrophicus* | Pd-PT3 | GGADNJ_00127 | BAC0378\|sugE\|sp\|P69937\|SUGE_ECOLI | 87.5 | 104 | 13 | 0 | 1 | 104 | 1 | 104 | 3.75e-59 | 172 | 99 | BAC0378\|sugE\|sp\|P69937\|SUGE_ECOLI |
| 290_chromosome | terC | *Phytobacter diazotrophicus* | Pd-PT3 | GGADNJ_03357 | BAC0388\|terC\|sp\|P18780\|TERC_ALCSP | 90.173 | 346 | 34 | 0 | 1 | 346 | 1 | 346 | 0 | 630 | 100 | BAC0388\|terC\|sp\|P18780\|TERC_ALCSP |
| 290_chromosome | terD | *Phytobacter diazotrophicus* | Pd-PT3 | GGADNJ_03356 | BAC0389\|terD\|sp\|P18781\|TERD_ALCSP | 95.312 | 192 | 9 | 0 | 1 | 192 | 1 | 192 | 2,43E-119 | 372 | 100 | BAC0389\|terD\|sp\|P18781\|TERD_ALCSP |
| 290_chromosome | terE | *Phytobacter diazotrophicus* | Pd-PT3 | GGADNJ_03355 | BAC0390\|terE\|sp\|P18782\|TERE_ALCSP | 89.005 | 191 | 21 | 0 | 1 | 191 | 1 | 191 | 3,48E-114 | 358 | 100 | BAC0390\|terE\|sp\|P18782\|TERE_ALCSP |
| 290_chromosome | terW | *Phytobacter diazotrophicus* | Pd-PT3 | GGADNJ_03367 | BAC0391\|terW\|sp\|P75010\|TERW_SERMA | 92.903 | 155 | 11 | 0 | 1 | 155 | 1 | 155 | 1,45E-88 | 291 | 100 | BAC0391\|terW\|sp\|P75010\|TERW_SERMA |
| 290_chromosome | terZ | *Phytobacter diazotrophicus* | Pd-PT3 | GGADNJ_03360 | BAC0392\|terZ\|sp\|Q52353\|TERZ_SERMA | 92.228 | 193 | 15 | 0 | 1 | 193 | 1 | 193 | 3,42E-108 | 343 | 100 | BAC0392\|terZ\|sp\|Q52353\|TERZ_SERMA |
| 290_chromosome | tolC | *Phytobacter diazotrophicus* | Pd-PT3 | GGADNJ_01944 | BAC0393\|tolC\|sp\|P02930\|TOLC_ECOLI | 86.27 | 488 | 55 | 3 | 1 | 480 | 1 | 484 | 0 | 825 | 99 | BAC0393\|tolC\|sp\|P02930\|TOLC_ECOLI |
| 290_chromosome | ychH | *Phytobacter diazotrophicus* | Pd-PT3 | GGADNJ_01401 | BAC0434\|ychH\|sp\|P0AB49\|YCHH_ECOLI | 84.783 | 92 | 13 | 1 | 1 | 91 | 1 | 92 | 1,77E-29 | 137 | 100 | BAC0434\|ychH\|sp\|P0AB49\|YCHH_ECOLI |
| 290_chromosome | yieF | *Phytobacter diazotrophicus* | Pd-PT3 | GGADNJ_03050 | BAC0541\|yieF\|sp\|P0AGE6\|YIEF_ECOLI | 86.096 | 187 | 26 | 0 | 1 | 187 | 1 | 187 | 1,01E-105 | 337 | 99 | BAC0541\|yieF\|sp\|P0AGE6\|YIEF_ECOLI |
| 290_chromosome | zntR/yhdM | *Phytobacter diazotrophicus* | Pd-PT3 | GGADNJ_02280 | BAC0462\|zntR/yhdM\|sp\|P0ACS5\|ZNTR_EC | 87.591 | 137 | 17 | 0 | 1 | 137 | 1 | 137 | 2.39e-90 | 254 | 99 | BAC0462\|zntR/yhdM\|sp\|P0ACS5\|ZNTR_ECO |
| 290_chromosome | znuB/yebI | *Phytobacter diazotrophicus* | Pd-PT3 | GGADNJ_02560 | BAC0464\|znuB/yebI\|sp\|P39832\|ZNUB_ECO | 93.487 | 261 | 17 | 0 | 1 | 261 | 1 | 261 | 2,13E-159 | 479 | 100 | BAC0464\|znuB/yebI\|sp\|P39832\|ZNUB_ECOL |
| 290_chromosome | znuC/yebM | *Phytobacter diazotrophicus* | Pd-PT3 | GGADNJ_02559 | BAC0465\|znuC/yebM\|sp\|P0A9X1\|ZNUC_EC | 88.4 | 250 | 29 | 0 | 1 | 250 | 1 | 250 | 5,21E-150 | 452 | 99 | BAC0465\|znuC/yebM\|sp\|P0A9X1\|ZNUC_ECO |
| 290_chromosome | zraR/hydH | *Phytobacter diazotrophicus* | Pd-PT3 | GGADNJ_00003 | BAC0467\|zraR/hydH\|sp\|P14375\|ZRAR_ECO | 83.521 | 443 | 71 | 1 | 1 | 443 | 1 | 441 | 0 | 746 | 100 | BAC0467\|zraR/hydH\|sp\|P14375\|ZRAR_ECOL |
| 290_chromosome | zupT/ygiE | *Phytobacter diazotrophicus* | Pd-PT3 | GGADNJ_01948 | BAC0469\|zupT/ygiE\|sp\|P0A8H3\|ZUPT_ECO | 88.803 | 259 | 27 | 1 | 1 | 259 | 1 | 257 | 9,00E-142 | 431 | 100 | BAC0469\|zupT/ygiE\|sp\|P0A8H3\|ZUPT_ECOL |
| 290_chromosome | zur/yjbK | *Phytobacter diazotrophicus* | Pd-PT3 | GGADNJ_04577 | BAC0470\|zur/yjbK\|sp\|P0AC51\|ZUR_ECOLI | 88.304 | 171 | 20 | 0 | 1 | 171 | 1 | 171 | 1.9e-114 | 317 | 100 | BAC0470\|zur/yjbK\|sp\|P0AC51\|ZUR_ECOLI |
| 296_chromosome | acrA | *Phytobacter diazotrophicus* | Pd-PT3 | OKHNPL_04135 | BAC0005\|acrA\|sp\|P0AE06\|ACRA_ECOLI | 84.171 | 398 | 62 | 1 | 1 | 398 | 1 | 397 | 0 | 642 | 100 | BAC0005\|acrA\|sp\|P0AE06\|ACRA_ECOLI |
| 296_chromosome | acrB | *Phytobacter diazotrophicus* | Pd-PT3 | OKHNPL_04136 | BAC0006\|acrB\|sp\|P31224\|ACRB_ECOLI | 89.323 | 1049 | 112 | 0 | 1 | 1049 | 1 | 1049 | 0 | 1910 | 100 | BAC0006\|acrB\|sp\|P31224\|ACRB_ECOLI |
| 296_chromosome | acrD | *Phytobacter diazotrophicus* | Pd-PT3 | OKHNPL_01532 | BAC0563\|acrD\|tr\|Q8ZN77\|Q8ZN77_SALTY | 90.821 | 1035 | 95 | 0 | 1 | 1035 | 1 | 1035 | 0 | 1949 | 99 | BAC0563\|acrD\|tr\|Q8ZN77\|Q8ZN77_SALTY |
| 296_chromosome | actP/yjcG | *Phytobacter diazotrophicus* | Pd-PT3 | OKHNPL_04944 | BAC0564\|actP/yjcG\|sp\|P32705\|ACTP_ECOL | 90.71 | 549 | 51 | 0 | 1 | 549 | 1 | 549 | 0 | 1009 | 100 | BAC0564\|actP/yjcG\|sp\|P32705\|ACTP_ECOLI |
| 296_chromosome | arsB | *Phytobacter diazotrophicus* | Pd-PT3 | OKHNPL_02494 | BAC0578\|arsB\|tr\|O50594\|O50594_ACIMU | 95.571 | 429 | 19 | 0 | 1 | 429 | 1 | 429 | 0 | 793 | 100 | BAC0578\|arsB\|tr\|O50594\|O50594_ACIMU |
| 296_chromosome | arsC | *Phytobacter diazotrophicus* | Pd-PT3 | OKHNPL_02495 | BAC0584\|arsC\|sp\|O50595\|ARSC_ACIMA | 94.326 | 141 | 8 | 0 | 1 | 141 | 1 | 141 | 6,54E-83 | 275 | 100 | BAC0584\|arsC\|sp\|O50595\|ARSC_ACIMA |
| 296_chromosome | arsR | *Phytobacter diazotrophicus* | Pd-PT3 | OKHNPL_02493 | BAC0589\|arsR\|sp\|P15905\|ARSR1_ECOLX | 88.793 | 116 | 13 | 0 | 1 | 116 | 2 | 117 | 9.42e-76 | 215 | 100 | BAC0589\|arsR\|sp\|P15905\|ARSR1_ECOLX |
| 296_chromosome | baeR | *Phytobacter diazotrophicus* | Pd-PT3 | OKHNPL_01836 | BAC0039\|baeR\|sp\|P69228\|BAER_ECOLI | 93.75 | 240 | 15 | 0 | 1 | 240 | 1 | 240 | 6,00E-154 | 461 | 100 | BAC0039\|baeR\|sp\|P69228\|BAER_ECOLI |
| 296_chromosome | bcr | *Phytobacter diazotrophicus* | Pd-PT3 | OKHNPL_01747 | BAC0041\|bcr\|sp\|P28246\|BCR_ECOLI | 85.859 | 396 | 56 | 0 | 1 | 396 | 1 | 396 | 0 | 662 | 99 | BAC0041\|bcr\|sp\|P28246\|BCR_ECOLI |
| 296_chromosome | copA | *Phytobacter diazotrophicus* | Pd-PT3 | OKHNPL_04114 | BAC0725\|copA\|sp\|Q59385\|COPA_ECOLI | 85.132 | 834 | 123 | 1 | 1 | 833 | 1 | 834 | 0 | 1392 | 100 | BAC0725\|copA\|sp\|Q59385\|COPA_ECOLI |
| 296_chromosome | corA | *Phytobacter diazotrophicus* | Pd-PT3 | OKHNPL_05119 | BAC0641\|corA\|sp\|P0A2R8\|CORA_SALTY | 95.253 | 316 | 15 | 0 | 1 | 316 | 1 | 316 | 0 | 616 | 100 | BAC0641\|corA\|sp\|P0A2R8\|CORA_SALTY |
| 296_chromosome | corC | *Phytobacter diazotrophicus* | Pd-PT3 | OKHNPL_03833 | BAC0088\|corC\|sp\|P0A2L3\|CORC_SALTY | 93.836 | 292 | 17 | 1 | 1 | 291 | 1 | 292 | 0 | 529 | 100 | BAC0088\|corC\|sp\|P0A2L3\|CORC_SALTY |
| 296_chromosome | corD | *Phytobacter diazotrophicus* | Pd-PT3 | OKHNPL_04523 | BAC0644\|corD\|sp\|Q56017\|APAG_SALTY | 85.6 | 125 | 18 | 0 | 1 | 125 | 1 | 125 | 1,25E-61 | 221 | 100 | BAC0644\|corD\|sp\|Q56017\|APAG_SALTY |
| 296_chromosome | cpxA | *Phytobacter diazotrophicus* | Pd-PT3 | OKHNPL_05237 | BAC0532\|cpxA\|tr\|C4WZK5\|C4WZK5_KLEPN | 94.53 | 457 | 25 | 0 | 1 | 457 | 1 | 457 | 0 | 822 | 100 | BAC0532\|cpxA\|tr\|C4WZK5\|C4WZK5_KLEPN |
| 296_chromosome | cpxR | *Phytobacter diazotrophicus* | Pd-PT3 | OKHNPL_05236 | BAC0533\|cpxR\|tr\|C4WZK6\|C4WZK6_KLEPN | 96.121 | 232 | 9 | 0 | 1 | 232 | 1 | 232 | 4.62e-155 | 425 | 100 | BAC0533\|cpxR\|tr\|C4WZK6\|C4WZK6_KLEPN |
| 296_chromosome | cueR/ybbI | *Phytobacter diazotrophicus* | Pd-PT3 | OKHNPL_04113 | BAC0105\|cueR/ybbI\|sp\|P0A9G4\|CUER_EC | 84.328 | 134 | 21 | 0 | 1 | 134 | 1 | 134 | 2.71e-86 | 243 | 97 | BAC0105\|cueR/ybbI\|sp\|P0A9G4\|CUER_ECO |
| 296_chromosome | cutA | *Phytobacter diazotrophicus* | Pd-PT3 | OKHNPL_04911 | BAC0113\|cutA\|sp\|P69488\|CUTA_ECOLI | 80.392 | 102 | 20 | 0 | 6 | 107 | 11 | 112 | 8.94e-61 | 177 | 95 | BAC0113\|cutA\|sp\|P69488\|CUTA_ECOLI |
| 296_chromosome | cutE/lnt | *Phytobacter diazotrophicus* | Pd-PT3 | OKHNPL_03834 | BAC0115\|cutE/lnt\|sp\|P23930\|LNT_ECOLI | 82.812 | 512 | 88 | 0 | 1 | 512 | 1 | 512 | 0 | 878 | 100 | BAC0115\|cutE/lnt\|sp\|P23930\|LNT_ECOLI |
| 296_chromosome | dsbA | *Phytobacter diazotrophicus* | Pd-PT3 | OKHNPL_05298 | BAC0136\|dsbA\|sp\|P0AEG4\|DSBA_ECOLI | 80.769 | 208 | 39 | 1 | 1 | 207 | 1 | 208 | 3,51E-114 | 360 | 100 | BAC0136\|dsbA\|sp\|P0AEG4\|DSBA_ECOLI |
| 296_chromosome | dsbB | *Phytobacter diazotrophicus* | Pd-PT3 | OKHNPL_03254 | BAC0137\|dsbB\|sp\|P0A6M2\|DSBB_ECOLI | 82.386 | 176 | 31 | 0 | 1 | 176 | 1 | 176 | 6,46E-97 | 311 | 100 | BAC0137\|dsbB\|sp\|P0A6M2\|DSBB_ECOLI |
| 296_chromosome | dsbC | *Phytobacter diazotrophicus* | Pd-PT3 | OKHNPL_00949 | BAC0138\|dsbC\|sp\|P0AEG6\|DSBC_ECOLI | 81.435 | 237 | 43 | 1 | 1 | 237 | 1 | 236 | 3,10E-132 | 408 | 100 | BAC0138\|dsbC\|sp\|P0AEG6\|DSBC_ECOLI |
| 296_chromosome | emmdR | *Phytobacter diazotrophicus* | Pd-PT3 | OKHNPL_01971 | BAC0146\|emmdR\|tr\|D5CJ69\|D5CJ69_ENTC | 89.542 | 459 | 48 | 0 | 1 | 459 | 1 | 459 | 0 | 825 | 99 | BAC0146\|emmdR\|tr\|D5CJ69\|D5CJ69_ENTCC |
| 296_chromosome | emrA | *Phytobacter diazotrophicus* | Pd-PT3 | OKHNPL_01268 | BAC0147\|emrA\|sp\|P27303\|EMRA_ECOLI | 83.077 | 390 | 66 | 0 | 1 | 390 | 1 | 390 | 0 | 659 | 100 | BAC0147\|emrA\|sp\|P27303\|EMRA_ECOLI |
| 296_chromosome | emrB | *Phytobacter diazotrophicus* | Pd-PT3 | OKHNPL_01267 | BAC0148\|emrB\|sp\|P0AEJ0\|EMRB_ECOLI | 94.024 | 502 | 30 | 0 | 1 | 502 | 1 | 502 | 0 | 939 | 98 | BAC0148\|emrB\|sp\|P0AEJ0\|EMRB_ECOLI |
| 296_chromosome | emrD | *Phytobacter diazotrophicus* | Pd-PT3 | OKHNPL_00027 | BAC0149\|emrD\|sp\|P31442\|EMRD_ECOLI | 82.188 | 393 | 69 | 1 | 1 | 393 | 1 | 392 | 0 | 567 | 95 | BAC0149\|emrD\|sp\|P31442\|EMRD_ECOLI |
| 296_chromosome | emrR | *Phytobacter diazotrophicus* | Pd-PT3 | OKHNPL_01269 | BAC0559\|emrR\|sp\|P0ACR9\|MPRA_ECOLI | 90.857 | 175 | 16 | 0 | 1 | 175 | 1 | 175 | 4.55e-121 | 334 | 99 | BAC0559\|emrR\|sp\|P0ACR9\|MPRA_ECOLI |
| 296_chromosome | fabI | *Phytobacter diazotrophicus* | Pd-PT3 | OKHNPL_02885 | BAC0156\|fabI\|sp\|P0AEK4\|FABI_ECOLI | 93.893 | 262 | 16 | 0 | 1 | 262 | 1 | 262 | 0 | 510 | 100 | BAC0156\|fabI\|sp\|P0AEK4\|FABI_ECOLI |
| 296_chromosome | fieF/yiip | *Phytobacter diazotrophicus* | Pd-PT3 | OKHNPL_05234 | BAC0167\|fieF/yiip\|sp\|P69380\|FIEF_ECOLI | 88.014 | 292 | 35 | 0 | 1 | 292 | 1 | 292 | 0 | 516 | 99 | BAC0167\|fieF/yiip\|sp\|P69380\|FIEF_ECOLI |
| 296_chromosome | glpF | *Phytobacter diazotrophicus* | Pd-PT3 | OKHNPL_05221 | BAC0181\|glpF\|sp\|P0AER0\|GLPF_ECOLI | 89.362 | 282 | 29 | 1 | 1 | 282 | 1 | 281 | 0 | 515 | 100 | BAC0181\|glpF\|sp\|P0AER0\|GLPF_ECOLI |
| 296_chromosome | ibpA | *Phytobacter diazotrophicus* | Pd-PT3 | OKHNPL_00017 | BAC0194\|ibpA\|sp\|P0C054\|IBPA_ECOLI | 94.161 | 137 | 8 | 0 | 1 | 137 | 1 | 137 | 9,34E-80 | 265 | 100 | BAC0194\|ibpA\|sp\|P0C054\|IBPA_ECOLI |
| 296_chromosome | ibpB | *Phytobacter diazotrophicus* | Pd-PT3 | OKHNPL_00018 | BAC0195\|ibpB\|sp\|P0C058\|IBPB_ECOLI | 80.282 | 142 | 28 | 0 | 1 | 142 | 1 | 142 | 1.6e-85 | 242 | 100 | BAC0195\|ibpB\|sp\|P0C058\|IBPB_ECOLI |
| 296_chromosome | iclR | *Phytobacter diazotrophicus* | Pd-PT3 | OKHNPL_05018 | BAC0196\|iclR\|sp\|P16528\|ICLR_ECOLI | 87.591 | 274 | 34 | 0 | 1 | 274 | 1 | 274 | 0 | 497 | 99 | BAC0196\|iclR\|sp\|P16528\|ICLR_ECOLI |
| 296_chromosome | kexD | *Phytobacter diazotrophicus* | Pd-PT3 | OKHNPL_02405 | BAC0492\|kexD\|tr\|A6TA71\|A6TA71_KLEP7 | 86.307 | 1037 | 142 | 0 | 1 | 1037 | 1 | 1037 | 0 | 1841 | 99 | BAC0492\|kexD\|tr\|A6TA71\|A6TA71_KLEP7 |
| 296_chromosome | kpnE | *Phytobacter diazotrophicus* | Pd-PT3 | OKHNPL_02514 | BAC0476\|kpnE\|tr\|C4X7Z3\|C4X7Z3_KLEPN | 81.667 | 120 | 22 | 0 | 1 | 120 | 1 | 120 | 1.69e-65 | 189 | 100 | BAC0476\|kpnE\|tr\|C4X7Z3\|C4X7Z3_KLEPN |
| 296_chromosome | kpnF | *Phytobacter diazotrophicus* | Pd-PT3 | OKHNPL_02515 | BAC0477\|kpnF\|tr\|C4X7Z4\|C4X7Z4_KLEPN | 82.569 | 109 | 19 | 0 | 1 | 109 | 1 | 109 | 3.51e-62 | 180 | 100 | BAC0477\|kpnF\|tr\|C4X7Z4\|C4X7Z4_KLEPN |
| 296_chromosome | kpnO | *Phytobacter diazotrophicus* | Pd-PT3 | OKHNPL_01725 | BAC0529\|kpnO\|tr\|C4XBC3\|C4XBC3_KLEPN | 82.4 | 375 | 54 | 3 | 1 | 373 | 1 | 365 | 0 | 609 | 100 | BAC0529\|kpnO\|tr\|C4XBC3\|C4XBC3_KLEPN |
| 296_chromosome | marA | *Phytobacter diazotrophicus* | Pd-PT3 | OKHNPL_02598 | BAC0560\|marA\|sp\|P0ACH5\|MARA_ECOLI | 92.126 | 127 | 10 | 0 | 1 | 127 | 1 | 127 | 2,63E-71 | 245 | 100 | BAC0560\|marA\|sp\|P0ACH5\|MARA_ECOLI |
| 296_chromosome | marR | *Phytobacter diazotrophicus* | Pd-PT3 | OKHNPL_02599 | BAC0561\|marR\|sp\|P27245\|MARR_ECOLI | 87.5 | 144 | 18 | 0 | 11 | 154 | 1 | 144 | 5,68E-79 | 266 | 94 | BAC0561\|marR\|sp\|P27245\|MARR_ECOLI |
| 296_chromosome | mdfA/cmr | *Phytobacter diazotrophicus* | Pd-PT3 | OKHNPL_03632 | BAC0208\|mdfA/cmr\|sp\|P0AEY8\|MDFA_ECO | 86.797 | 409 | 54 | 0 | 1 | 409 | 1 | 409 | 0 | 712 | 99 | BAC0208\|mdfA/cmr\|sp\|P0AEY8\|MDFA_ECOL |
| 296_chromosome | mdtB/yegN | *Phytobacter diazotrophicus* | Pd-PT3 | OKHNPL_01840 | BAC0211\|mdtB/yegN\|sp\|P76398\|MDTB_EC | 90.192 | 1040 | 102 | 0 | 1 | 1040 | 1 | 1040 | 0 | 1837 | 100 | BAC0211\|mdtB/yegN\|sp\|P76398\|MDTB_ECO |
| 296_chromosome | mdtC/yegO | *Phytobacter diazotrophicus* | Pd-PT3 | OKHNPL_01839 | BAC0212\|mdtC/yegO\|sp\|P76399\|MDTC_EC | 89.659 | 1025 | 106 | 0 | 1 | 1025 | 1 | 1025 | 0 | 1822 | 100 | BAC0212\|mdtC/yegO\|sp\|P76399\|MDTC_ECO |
| 296_chromosome | mdtG/yceE | *Phytobacter diazotrophicus* | Pd-PT3 | OKHNPL_02078 | BAC0215\|mdtG/yceE\|sp\|P25744\|MDTG_EC | 83.168 | 404 | 68 | 0 | 2 | 405 | 5 | 408 | 0 | 660 | 99 | BAC0215\|mdtG/yceE\|sp\|P25744\|MDTG_ECO |
| 296_chromosome | mdtK/ydhE | *Phytobacter diazotrophicus* | Pd-PT3 | OKHNPL_02309 | BAC0218\|mdtK/ydhE\|sp\|P37340\|MDTK_EC | 89.497 | 457 | 48 | 0 | 1 | 457 | 1 | 457 | 0 | 815 | 100 | BAC0218\|mdtK/ydhE\|sp\|P37340\|MDTK_ECO |
| 296_chromosome | merA | *Phytobacter diazotrophicus* | Pd-PT3 | OKHNPL_00536 | sp\|Q51772\|MERA_PSEFL | 99.635 | 548 | 2 | 0 | 1 | 548 | 1 | 548 | 0 | 1105 | 100 | sp\|Q51772\|MERA_PSEFL |
| 296_chromosome | merD | *Phytobacter diazotrophicus* | Pd-PT3 | OKHNPL_00535 | BAC0666\|merD\|tr\|O66018\|O66018_PSEST | 98.347 | 121 | 2 | 0 | 1 | 121 | 1 | 121 | 8.27e-83 | 233 | 100 | BAC0666\|merD\|tr\|O66018\|O66018_PSEST |
| 296_chromosome | merE | *Phytobacter diazotrophicus* | Pd-PT3 | OKHNPL_00534 | BAC0672\|merE\|tr\|Q79BE4\|Q79BE4_PSEST | 98.718 | 78 | 1 | 0 | 1 | 78 | 1 | 78 | 2.82e-53 | 155 | 100 | BAC0672\|merE\|tr\|Q79BE4\|Q79BE4_PSEST |
| 296_chromosome | merF | *Phytobacter diazotrophicus* | Pd-PT3 | OKHNPL_00537 | BAC0228\|merF\|tr\|Q2QCN0\|Q2QCN0_9PSE | 100 | 81 | 0 | 0 | 1 | 81 | 1 | 81 | 8,24E-40 | 159 | 100 | BAC0228\|merF\|tr\|Q2QCN0\|Q2QCN0_9PSED |
| 296_chromosome | merP | *Phytobacter diazotrophicus* | Pd-PT3 | OKHNPL_00538 | sp\|Q51770\|MERP_PSEFL | 100 | 91 | 0 | 0 | 1 | 91 | 1 | 91 | 4.01e-62 | 179 | 100 | sp\|Q51770\|MERP_PSEFL |
| 296_chromosome | merR2 | *Phytobacter diazotrophicus* | Pd-PT3 | OKHNPL_00540 | BAC0688\|merR2\|tr\|Q79B70\|Q79B70_PSEST | 94.444 | 144 | 8 | 0 | 1 | 144 | 1 | 144 | 1,18E-85 | 283 | 100 | BAC0688\|merR2\|tr\|Q79B70\|Q79B70_PSEST |
| 296_chromosome | merT | *Phytobacter diazotrophicus* | Pd-PT3 | OKHNPL_00539 | sp\|Q51769\|MERT_PSEFL | 99.138 | 116 | 1 | 0 | 1 | 116 | 1 | 116 | 4,95E-63 | 223 | 100 | sp\|Q51769\|MERT_PSEFL |

| | | | | | | | | | | | | | | | | | | |
|---|---|---|---|---|---|---|---|---|---|---|---|---|---|---|---|---|---|---|
| 296_chromosome | mgtA | *Phytobacter diazotrophicus* | Pd-PT3 | | OKHNPL_04785 | BAC0087\|mgtA\|sp\|P0ABB8\|ATMA_ECOLI | 85.017 | 901 | 132 | 1 | 1 | 901 | 1 | 898 | 0 | 1599 | 100 | BAC0087\|mgtA\|sp\|P0ABB8\|ATMA_ECOLI |
| 296_chromosome | mntH/yfeP | *Phytobacter diazotrophicus* | Pd-PT3 | | OKHNPL_01574 | BAC0251\|mntH/yfeP\|sp\|P0A769\|MNTH_ECO | 90.049 | 412 | 41 | 0 | 1 | 412 | 1 | 412 | 0 | 730 | 100 | BAC0251\|mntH/yfeP\|sp\|P0A769\|MNTH_ECOL |
| 296_chromosome | mntP/yebN | *Phytobacter diazotrophicus* | Pd-PT3 | | OKHNPL_03280 | BAC0252\|mntP/yebN\|sp\|P76264\|MNTP_ECO | 82.258 | 186 | 33 | 0 | 1 | 186 | 1 | 186 | 3.58e-113 | 315 | 99 | BAC0252\|mntP/yebN\|sp\|P76264\|MNTP_ECO |
| 296_chromosome | mntR | *Phytobacter diazotrophicus* | Pd-PT3 | | OKHNPL_03692 | BAC0253\|mntR\|sp\|P0A9F1\|MNTR_ECOLI | 89.542 | 153 | 15 | 1 | 1 | 152 | 1 | 153 | 6,73E-81 | 269 | 97 | BAC0253\|mntR\|sp\|P0A9F1\|MNTR_ECOLI |
| 296_chromosome | modA | *Phytobacter diazotrophicus* | Pd-PT3 | | OKHNPL_03750 | BAC0609\|modA\|sp\|P37329\|MODA_ECOLI | 84.314 | 255 | 40 | 0 | 1 | 255 | 1 | 255 | 1,48E-145 | 444 | 99 | BAC0609\|modA\|sp\|P37329\|MODA_ECOLI |
| 296_chromosome | modB | *Phytobacter diazotrophicus* | Pd-PT3 | | OKHNPL_03749 | BAC0610\|modB\|sp\|P0AF01\|MODB_ECOLI | 91.703 | 229 | 19 | 0 | 1 | 229 | 1 | 229 | 1.23e-140 | 388 | 100 | BAC0610\|modB\|sp\|P0AF01\|MODB_ECOLI |
| 296_chromosome | modC | *Phytobacter diazotrophicus* | Pd-PT3 | | OKHNPL_03748 | BAC0611\|modC\|sp\|P09833\|MODC_ECOLI | 85.795 | 352 | 50 | 0 | 1 | 352 | 1 | 352 | 0 | 582 | 100 | BAC0611\|modC\|sp\|P09833\|MODC_ECOLI |
| 296_chromosome | modE | *Phytobacter diazotrophicus* | Pd-PT3 | | OKHNPL_03753 | BAC0608\|modE\|sp\|P0A9G8\|MODE_ECOLI | 81.679 | 262 | 48 | 0 | 1 | 262 | 1 | 262 | 1.03e-141 | 394 | 100 | BAC0608\|modE\|sp\|P0A9G8\|MODE_ECOLI |
| 296_chromosome | ncrA | *Phytobacter diazotrophicus* | Pd-PT3 | | OKHNPL_00760 | BAC0698\|ncrA\|tr\|Q1KLR2\|Q1KLR2_SERMA | 82.407 | 432 | 76 | 0 | 1 | 432 | 1 | 432 | 0 | 718 | 100 | BAC0698\|ncrA\|tr\|Q1KLR2\|Q1KLR2_SERMA |
| 296_chromosome | ncrC | *Phytobacter diazotrophicus* | Pd-PT3 | | OKHNPL_00762 | BAC0265\|ncrC\|tr\|D5CKG5\|D5CKG5_ENTCC | 86.649 | 382 | 43 | 2 | 1 | 382 | 1 | 374 | 0 | 683 | 99 | BAC0265\|ncrC\|tr\|D5CKG5\|D5CKG5_ENTCC |
| 296_chromosome | nfsA | *Phytobacter diazotrophicus* | Pd-PT3 | | OKHNPL_03617 | BAC0540\|nfsA\|sp\|P17117\|NFSA_ECOLI | 82.083 | 240 | 43 | 0 | 1 | 240 | 1 | 240 | 1,13E-128 | 399 | 100 | BAC0540\|nfsA\|sp\|P17117\|NFSA_ECOLI |
| 296_chromosome | nikA | *Phytobacter diazotrophicus* | Pd-PT3 | | OKHNPL_00318 | BAC0270\|nikA\|sp\|P33590\|NIKA_ECOLI | 81.262 | 523 | 98 | 0 | 1 | 523 | 2 | 524 | 0 | 902 | 100 | BAC0270\|nikA\|sp\|P33590\|NIKA_ECOLI |
| 296_chromosome | nikB | *Phytobacter diazotrophicus* | Pd-PT3 | | OKHNPL_00317 | BAC0271\|nikB\|sp\|P33591\|NIKB_ECOLI | 83.758 | 314 | 51 | 0 | 1 | 314 | 1 | 314 | 0 | 545 | 100 | BAC0271\|nikB\|sp\|P33591\|NIKB_ECOLI |
| 296_chromosome | nikC | *Phytobacter diazotrophicus* | Pd-PT3 | | OKHNPL_00316 | BAC0272\|nikC\|sp\|P0AFA9\|NIKC_ECOLI | 84.477 | 277 | 43 | 0 | 1 | 277 | 1 | 277 | 5.59e-163 | 449 | 100 | BAC0272\|nikC\|sp\|P0AFA9\|NIKC_ECOLI |
| 296_chromosome | nikR | *Phytobacter diazotrophicus* | Pd-PT3 | | OKHNPL_00313 | BAC0275\|nikR\|sp\|P0A6Z6\|NIKR_ECOLI | 82.576 | 132 | 23 | 0 | 1 | 132 | 1 | 132 | 2,03E-52 | 199 | 89 | BAC0275\|nikR\|sp\|P0A6Z6\|NIKR_ECOLI |
| 296_chromosome | nirB | *Phytobacter diazotrophicus* | Pd-PT3 | | OKHNPL_00761 | BAC0277\|nirB\|tr\|Q6RUG2\|Q6RUG2_KLEOX | 85.393 | 89 | 13 | 0 | 1 | 89 | 1 | 89 | 6,43E-39 | 158 | 100 | BAC0277\|nirB\|tr\|Q6RUG2\|Q6RUG2_KLEOX |
| 296_chromosome | oqxA | *Phytobacter diazotrophicus* | Pd-PT3 | | OKHNPL_03131 | BAC0294\|oqxA\|tr\|Q69HW3\|Q69HW3_ECOL | 90.537 | 391 | 37 | 0 | 1 | 391 | 1 | 391 | 0 | 682 | 100 | BAC0294\|oqxA\|tr\|Q69HW3\|Q69HW3_ECOLX |
| 296_chromosome | oqxB | *Phytobacter diazotrophicus* | Pd-PT3 | | OKHNPL_03132 | BAC0295\|oqxB\|tr\|Q69HW2\|Q69HW2_ECOL | 96.952 | 1050 | 32 | 0 | 1 | 1050 | 1 | 1050 | 0 | 2056 | 100 | BAC0295\|oqxB\|tr\|Q69HW2\|Q69HW2_ECOLX |
| 296_chromosome | ostA/lptD | *Phytobacter diazotrophicus* | Pd-PT3 | | OKHNPL_04519 | BAC0296\|ostA/lptD\|sp\|P31554\|LPTD_ECOLI | 80.838 | 788 | 144 | 3 | 9 | 793 | 1 | 784 | 0 | 1347 | 99 | BAC0296\|ostA/lptD\|sp\|P31554\|LPTD_ECOLI |
| 296_chromosome | oxyRkp | *Phytobacter diazotrophicus* | Pd-PT3 | | OKHNPL_05185 | BAC0536\|oxyRkp\|tr\|C4WZN6\|C4WZN6_KLE | 97.705 | 305 | 7 | 0 | 1 | 305 | 1 | 305 | 0 | 611 | 100 | BAC0536\|oxyRkp\|tr\|C4WZN6\|C4WZN6_KLEP |
| 296_chromosome | phoB | *Phytobacter diazotrophicus* | Pd-PT3 | | OKHNPL_02156 | BAC0530\|phoB\|tr\|C4X6T6\|C4X6T6_KLEPN | 90.991 | 222 | 20 | 0 | 1 | 222 | 15 | 236 | 3,26E-136 | 417 | 99 | BAC0530\|phoB\|tr\|C4X6T6\|C4X6T6_KLEPN |
| 296_chromosome | phoR | *Phytobacter diazotrophicus* | Pd-PT3 | | OKHNPL_02155 | BAC0531\|phoR\|tr\|C4X6T5\|C4X6T5_KLEPN | 81.328 | 482 | 89 | 1 | 1 | 481 | 1 | 482 | 0 | 830 | 99 | BAC0531\|phoR\|tr\|C4X6T5\|C4X6T5_KLEPN |
| 296_chromosome | pitA | *Phytobacter diazotrophicus* | Pd-PT3 | | OKHNPL_00271 | BAC0312\|pitA\|sp\|P0AFJ7\|PITA_ECOLI | 86.172 | 499 | 68 | 1 | 1 | 498 | 1 | 499 | 0 | 848 | 100 | BAC0312\|pitA\|sp\|P0AFJ7\|PITA_ECOLI |
| 296_chromosome | pstA | *Phytobacter diazotrophicus* | Pd-PT3 | | OKHNPL_05339 | BAC0315\|pstA\|sp\|P07654\|PSTA_ECOLI | 91.525 | 295 | 25 | 0 | 1 | 295 | 1 | 295 | 0 | 544 | 100 | BAC0315\|pstA\|sp\|P07654\|PSTA_ECOLI |
| 296_chromosome | pstB | *Phytobacter diazotrophicus* | Pd-PT3 | | OKHNPL_05340 | BAC0316\|pstB\|sp\|P0AAH0\|PSTB_ECOLI | 97.276 | 257 | 7 | 0 | 1 | 257 | 1 | 257 | 0 | 526 | 100 | BAC0316\|pstB\|sp\|P0AAH0\|PSTB_ECOLI |
| 296_chromosome | pstC | *Phytobacter diazotrophicus* | Pd-PT3 | | OKHNPL_05338 | BAC0317\|pstC\|sp\|P0AGH8\|PSTC_ECOLI | 94.671 | 319 | 17 | 0 | 1 | 319 | 1 | 319 | 0 | 592 | 100 | BAC0317\|pstC\|sp\|P0AGH8\|PSTC_ECOLI |
| 296_chromosome | pstS | *Phytobacter diazotrophicus* | Pd-PT3 | | OKHNPL_05337 | BAC0318\|pstS\|sp\|P0AG82\|PSTS_ECOLI | 87.572 | 346 | 43 | 0 | 1 | 346 | 1 | 346 | 0 | 601 | 100 | BAC0318\|pstS\|sp\|P0AG82\|PSTS_ECOLI |
| 296_chromosome | rcnR/yohL | *Phytobacter diazotrophicus* | Pd-PT3 | | OKHNPL_01450 | BAC0332\|rcnR/yohL\|sp\|P64530\|RCNR_ECO | 87.778 | 90 | 11 | 0 | 1 | 90 | 1 | 90 | 2,23E-39 | 161 | 100 | BAC0332\|rcnR/yohL\|sp\|P64530\|RCNR_ECOL |
| 296_chromosome | robA | *Phytobacter diazotrophicus* | Pd-PT3 | | OKHNPL_04595 | BAC0334\|robA\|sp\|P0ACI0\|ROB_ECOLI | 82.007 | 289 | 52 | 0 | 1 | 289 | 1 | 289 | 0 | 498 | 100 | BAC0334\|robA\|sp\|P0ACI0\|ROB_ECOLI |
| 296_chromosome | rpoS | *Phytobacter diazotrophicus* | Pd-PT3 | | OKHNPL_01178 | BAC0335\|rpoS\|sp\|P35540\|RPOS_SHIFL | 98.788 | 330 | 4 | 0 | 1 | 330 | 1 | 330 | 0 | 652 | 100 | BAC0335\|rpoS\|sp\|P35540\|RPOS_SHIFL |
| 296_chromosome | smdA | *Phytobacter diazotrophicus* | Pd-PT3 | | OKHNPL_04166 | BAC0353\|smdA\|tr\|A7VN01\|A7VN01_SERMA | 81.261 | 587 | 110 | 0 | 1 | 587 | 1 | 587 | 0 | 953 | 100 | BAC0353\|smdA\|tr\|A7VN01\|A7VN01_SERMA |
| 296_chromosome | sodA | *Phytobacter diazotrophicus* | Pd-PT3 | | OKHNPL_05241 | BAC0368\|sodA\|sp\|P00448\|SODM_ECOLI | 96.117 | 206 | 8 | 0 | 1 | 206 | 1 | 206 | 1,37E-135 | 414 | 100 | BAC0368\|sodA\|sp\|P00448\|SODM_ECOLI |
| 296_chromosome | sodB | *Phytobacter diazotrophicus* | Pd-PT3 | | OKHNPL_02319 | BAC0707\|sodB\|sp\|P0AGD3\|SODF_ECOLI | 90.155 | 193 | 19 | 0 | 1 | 193 | 1 | 193 | 7,15E-118 | 365 | 100 | BAC0707\|sodB\|sp\|P0AGD3\|SODF_ECOLI |
| 296_chromosome | soxR | *Phytobacter diazotrophicus* | Pd-PT3 | | OKHNPL_04954 | BAC0370\|soxR\|sp\|P0ACS2\|SOXR_ECOLI | 88.816 | 152 | 17 | 0 | 1 | 152 | 1 | 152 | 2.29e-100 | 280 | 100 | BAC0370\|soxR\|sp\|P0ACS2\|SOXR_ECOLI |
| 296_chromosome | soxS | *Phytobacter diazotrophicus* | Pd-PT3 | | OKHNPL_04955 | BAC0371\|soxS\|sp\|P0A9E2\|SOXS_ECOLI | 90.476 | 105 | 10 | 0 | 1 | 105 | 1 | 105 | 3.8e-69 | 197 | 98 | BAC0371\|soxS\|sp\|P0A9E2\|SOXS_ECOLI |
| 296_chromosome | sugE | *Phytobacter diazotrophicus* | Pd-PT3 | | OKHNPL_04895 | BAC0378\|sugE\|sp\|P69937\|SUGE_ECOLI | 87.5 | 104 | 13 | 0 | 1 | 104 | 1 | 104 | 3.75e-59 | 172 | 99 | BAC0378\|sugE\|sp\|P69937\|SUGE_ECOLI |
| 296_chromosome | terC | *Phytobacter diazotrophicus* | Pd-PT3 | | OKHNPL_04732 | BAC0388\|terC\|sp\|P18780\|TERC_ALCSP | 90.173 | 346 | 34 | 0 | 1 | 346 | 1 | 346 | 0 | 630 | 100 | BAC0388\|terC\|sp\|P18780\|TERC_ALCSP |
| 296_chromosome | terD | *Phytobacter diazotrophicus* | Pd-PT3 | | OKHNPL_04731 | BAC0389\|terD\|sp\|P18781\|TERD_ALCSP | 95.312 | 192 | 9 | 0 | 1 | 192 | 1 | 192 | 2,43E-119 | 372 | 100 | BAC0389\|terD\|sp\|P18781\|TERD_ALCSP |
| 296_chromosome | terE | *Phytobacter diazotrophicus* | Pd-PT3 | | OKHNPL_04730 | BAC0390\|terE\|sp\|P18782\|TERE_ALCSP | 89.005 | 191 | 21 | 0 | 1 | 191 | 1 | 191 | 3,48E-114 | 358 | 100 | BAC0390\|terE\|sp\|P18782\|TERE_ALCSP |
| 296_chromosome | terW | *Phytobacter diazotrophicus* | Pd-PT3 | | OKHNPL_04742 | BAC0391\|terW\|sp\|P75010\|TERW_SERMA | 92.903 | 155 | 11 | 0 | 1 | 155 | 1 | 155 | 1,45E-88 | 291 | 100 | BAC0391\|terW\|sp\|P75010\|TERW_SERMA |
| 296_chromosome | terZ | *Phytobacter diazotrophicus* | Pd-PT3 | | OKHNPL_04735 | BAC0392\|terZ\|sp\|Q52353\|TERZ_SERMA | 92.228 | 193 | 15 | 0 | 1 | 193 | 1 | 193 | 3,42E-108 | 343 | 100 | BAC0392\|terZ\|sp\|Q52353\|TERZ_SERMA |
| 296_chromosome | tolC | *Phytobacter diazotrophicus* | Pd-PT3 | | OKHNPL_00805 | BAC0393\|tolC\|sp\|P02930\|TOLC_ECOLI | 86.27 | 488 | 55 | 3 | 1 | 480 | 1 | 484 | 0 | 825 | 99 | BAC0393\|tolC\|sp\|P02930\|TOLC_ECOLI |
| 296_chromosome | ychH | *Phytobacter diazotrophicus* | Pd-PT3 | | OKHNPL_02980 | BAC0434\|ychH\|sp\|P0AB49\|YCHH_ECOLI | 84.783 | 92 | 13 | 1 | 1 | 91 | 1 | 92 | 1,77E-29 | 137 | 100 | BAC0434\|ychH\|sp\|P0AB49\|YCHH_ECOLI |
| 296_chromosome | yieF | *Phytobacter diazotrophicus* | Pd-PT3 | | OKHNPL_05347 | BAC0541\|yieF\|sp\|P0AGE6\|YIEF_ECOLI | 86.096 | 187 | 26 | 0 | 1 | 187 | 1 | 187 | 1,01E-105 | 337 | 99 | BAC0541\|yieF\|sp\|P0AGE6\|YIEF_ECOLI |
| 296_chromosome | zntR/yhdM | *Phytobacter diazotrophicus* | Pd-PT3 | | OKHNPL_00488 | BAC0462\|zntR/yhdM\|sp\|P0ACS5\|ZNTR_ECO | 87.591 | 137 | 17 | 0 | 1 | 137 | 1 | 137 | 2.39e-90 | 254 | 99 | BAC0462\|zntR/yhdM\|sp\|P0ACS5\|ZNTR_ECO |
| 296_chromosome | znuB/yebI | *Phytobacter diazotrophicus* | Pd-PT3 | | OKHNPL_03322 | BAC0464\|znuB/yebI\|sp\|P39832\|ZNUB_ECOL | 93.487 | 261 | 17 | 0 | 1 | 261 | 1 | 261 | 2,13E-159 | 479 | 100 | BAC0464\|znuB/yebI\|sp\|P39832\|ZNUB_ECOL |
| 296_chromosome | znuC/yebM | *Phytobacter diazotrophicus* | Pd-PT3 | | OKHNPL_03321 | BAC0465\|znuC/yebM\|sp\|P0A9X1\|ZNUC_EC | 88.4 | 250 | 29 | 0 | 1 | 250 | 1 | 250 | 5,21E-150 | 452 | 99 | BAC0465\|znuC/yebM\|sp\|P0A9X1\|ZNUC_ECO |
| 296_chromosome | zraR/hydH | *Phytobacter diazotrophicus* | Pd-PT3 | | OKHNPL_05035 | BAC0467\|zraR/hydH\|sp\|P14375\|ZRAR_ECO | 83.521 | 443 | 71 | 1 | 1 | 443 | 1 | 441 | 0 | 746 | 100 | BAC0467\|zraR/hydH\|sp\|P14375\|ZRAR_ECOL |
| 296_chromosome | zupT/ygiE | *Phytobacter diazotrophicus* | Pd-PT3 | | OKHNPL_00801 | BAC0469\|zupT/ygiE\|sp\|P0A8H3\|ZUPT_ECO | 88.803 | 259 | 27 | 1 | 1 | 259 | 1 | 257 | 9,00E-142 | 431 | 100 | BAC0469\|zupT/ygiE\|sp\|P0A8H3\|ZUPT_ECOL |
| 296_chromosome | zur/yjbK | *Phytobacter diazotrophicus* | Pd-PT3 | | OKHNPL_04974 | BAC0470\|zur/yjbK\|sp\|P0AC51\|ZUR_ECOLI | 88.304 | 171 | 20 | 0 | 1 | 171 | 1 | 171 | 1.9e-114 | 317 | 100 | BAC0470\|zur/yjbK\|sp\|P0AC51\|ZUR_ECOLI |
| 296_plasmid_AA831_1 | arsA | *Phytobacter diazotrophicus* | Pd-PT3 | 2 | BNBJND_0070 | BAC0030\|arsA\|sp\|P52145\|ARSA2_ECOLX | 98.971 | 583 | 6 | 0 | 1 | 583 | 1 | 583 | 0 | 1177 | 100 | BAC0030\|arsA\|sp\|P52145\|ARSA2_ECOLX |
| 296_plasmid_AA831_1 | arsB | *Phytobacter diazotrophicus* | Pd-PT3 | 2 | BNBJND_0071 | BAC0576\|arsB\|sp\|P52146\|ARSB2_ECOLX | 99.534 | 429 | 2 | 0 | 1 | 429 | 1 | 429 | 0 | 822 | 100 | BAC0576\|arsB\|sp\|P52146\|ARSB2_ECOLX |
| 296_plasmid_AA831_1 | arsB | *Phytobacter diazotrophicus* | Pd-PT3 | 2 | BNBJND_0125 | BAC0577\|arsB\|sp\|P74985\|ARSB_YEREN | 90.676 | 429 | 40 | 0 | 27 | 455 | 1 | 429 | 0 | 762 | 94 | BAC0577\|arsB\|sp\|P74985\|ARSB_YEREN |
| 296_plasmid_AA831_1 | arsC | *Phytobacter diazotrophicus* | Pd-PT3 | 2 | BNBJND_0072 | BAC0583\|arsC\|sp\|P52147\|ARSC2_ECOLX | 99.291 | 141 | 1 | 0 | 1 | 141 | 1 | 141 | 1.43e-102 | 285 | 100 | BAC0583\|arsC\|sp\|P52147\|ARSC2_ECOLX |
| 296_plasmid_AA831_1 | arsC | *Phytobacter diazotrophicus* | Pd-PT3 | 2 | BNBJND_0126 | BAC0584\|arsC\|sp\|O50595\|ARSC_ACIMA | 85.106 | 141 | 21 | 0 | 1 | 141 | 1 | 141 | 2.38e-93 | 261 | 100 | BAC0584\|arsC\|sp\|O50595\|ARSC_ACIMA |
| 296_plasmid_AA831_1 | arsD | *Phytobacter diazotrophicus* | Pd-PT3 | 2 | BNBJND_0069 | BAC0587\|arsD\|sp\|P52148\|ARSD2_ECOLX | 98.333 | 120 | 2 | 0 | 1 | 120 | 1 | 120 | 1,76E-71 | 245 | 100 | BAC0587\|arsD\|sp\|P52148\|ARSD2_ECOLX |
| 296_plasmid_AA831_1 | arsH | *Phytobacter diazotrophicus* | Pd-PT3 | 2 | BNBJND_0123 | BAC0034\|arsH\|tr\|E8PS81\|E8PS81_YERPE | 91.379 | 232 | 20 | 0 | 1 | 232 | 1 | 232 | 6.52e-163 | 445 | 100 | BAC0034\|arsH\|tr\|E8PS81\|E8PS81_YERPE |
| 296_plasmid_AA831_1 | arsR | *Phytobacter diazotrophicus* | Pd-PT3 | 2 | BNBJND_0068 | BAC0591\|arsR\|sp\|P52144\|ARSR2_ECOLX | 100 | 117 | 0 | 0 | 1 | 117 | 1 | 117 | 2.09e-84 | 237 | 100 | BAC0591\|arsR\|sp\|P52144\|ARSR2_ECOLX |
| 296_plasmid_AA831_1 | arsR | *Phytobacter diazotrophicus* | Pd-PT3 | 2 | BNBJND_0124 | BAC0588\|arsR\|tr\|P74986\|P74986_YEREN | 83.168 | 101 | 16 | 1 | 1 | 100 | 1 | 101 | 2.19e-60 | 176 | 94 | BAC0588\|arsR\|tr\|P74986\|P74986_YEREN |
| 296_plasmid_AA831_1 | merA | *Phytobacter diazotrophicus* | Pd-PT3 | 2 | BNBJND_0082 | sp\|Q51772\|MERA_PSEFL | 99.635 | 548 | 2 | 0 | 1 | 548 | 1 | 548 | 0 | 1105 | 100 | sp\|Q51772\|MERA_PSEFL |
| 296_plasmid_AA831_1 | merA | *Phytobacter diazotrophicus* | Pd-PT3 | 2 | BNBJND_0103 | sp\|Q51772\|MERA_PSEFL | 99.635 | 548 | 2 | 0 | 1 | 548 | 1 | 548 | 0 | 1105 | 100 | sp\|Q51772\|MERA_PSEFL |
| 296_plasmid_AA831_1 | merD | *Phytobacter diazotrophicus* | Pd-PT3 | 2 | BNBJND_0081 | BAC0666\|merD\|tr\|O66018\|O66018_PSEST | 98.347 | 121 | 2 | 0 | 1 | 121 | 1 | 121 | 8.27e-83 | 233 | 100 | BAC0666\|merD\|tr\|O66018\|O66018_PSEST |
| 296_plasmid_AA831_1 | merD | *Phytobacter diazotrophicus* | Pd-PT3 | 2 | BNBJND_0104 | BAC0666\|merD\|tr\|O66018\|O66018_PSEST | 98.347 | 121 | 2 | 0 | 1 | 121 | 1 | 121 | 8.27e-83 | 233 | 100 | BAC0666\|merD\|tr\|O66018\|O66018_PSEST |
| 296_plasmid_AA831_1 | merE | *Phytobacter diazotrophicus* | Pd-PT3 | 2 | BNBJND_0080 | BAC0672\|merE\|tr\|Q79BE4\|Q79BE4_PSEST | 98.718 | 78 | 1 | 0 | 1 | 78 | 1 | 78 | 2.82e-53 | 155 | 100 | BAC0672\|merE\|tr\|Q79BE4\|Q79BE4_PSEST |
| 296_plasmid_AA831_1 | merE | *Phytobacter diazotrophicus* | Pd-PT3 | 2 | BNBJND_0105 | BAC0672\|merE\|tr\|Q79BE4\|Q79BE4_PSEST | 98.718 | 78 | 1 | 0 | 1 | 78 | 1 | 78 | 2.82e-53 | 155 | 100 | BAC0672\|merE\|tr\|Q79BE4\|Q79BE4_PSEST |
| 296_plasmid_AA831_1 | merF | *Phytobacter diazotrophicus* | Pd-PT3 | 2 | BNBJND_0083 | BAC0228\|merF\|tr\|Q2QCN0\|Q2QCN0_9PSED | 100 | 81 | 0 | 0 | 1 | 81 | 1 | 81 | 8,24E-40 | 159 | 100 | BAC0228\|merF\|tr\|Q2QCN0\|Q2QCN0_9PSED |
| 296_plasmid_AA831_1 | merF | *Phytobacter diazotrophicus* | Pd-PT3 | 2 | BNBJND_0102 | BAC0228\|merF\|tr\|Q2QCN0\|Q2QCN0_9PSED | 100 | 81 | 0 | 0 | 1 | 81 | 1 | 81 | 8,24E-40 | 159 | 100 | BAC0228\|merF\|tr\|Q2QCN0\|Q2QCN0_9PSED |
| 296_plasmid_AA831_1 | merP | *Phytobacter diazotrophicus* | Pd-PT3 | 2 | BNBJND_0084 | sp\|Q51770\|MERP_PSEFL | 100 | 91 | 0 | 0 | 1 | 91 | 1 | 91 | 4.01e-62 | 179 | 100 | sp\|Q51770\|MERP_PSEFL |
| 296_plasmid_AA831_1 | merP | *Phytobacter diazotrophicus* | Pd-PT3 | 2 | BNBJND_0101 | sp\|Q51770\|MERP_PSEFL | 100 | 91 | 0 | 0 | 1 | 91 | 1 | 91 | 4.01e-62 | 179 | 100 | sp\|Q51770\|MERP_PSEFL |
| 296_plasmid_AA831_1 | merR2 | *Phytobacter diazotrophicus* | Pd-PT3 | 2 | BNBJND_0086 | BAC0688\|merR2\|tr\|Q79B70\|Q79B70_PSEST | 94.444 | 144 | 8 | 0 | 1 | 144 | 1 | 144 | 1,18E-85 | 283 | 100 | BAC0688\|merR2\|tr\|Q79B70\|Q79B70_PSEST |
| 296_plasmid_AA831_1 | merR2 | *Phytobacter diazotrophicus* | Pd-PT3 | 2 | BNBJND_0099 | BAC0688\|merR2\|tr\|Q79B70\|Q79B70_PSEST | 94.444 | 144 | 8 | 0 | 1 | 144 | 1 | 144 | 1,18E-85 | 283 | 100 | BAC0688\|merR2\|tr\|Q79B70\|Q79B70_PSEST |
| 296_plasmid_AA831_1 | merT | *Phytobacter diazotrophicus* | Pd-PT3 | 2 | BNBJND_0085 | sp\|Q51769\|MERT_PSEFL | 99.138 | 116 | 1 | 0 | 1 | 116 | 1 | 116 | 4,95E-63 | 223 | 100 | sp\|Q51769\|MERT_PSEFL |
| 296_plasmid_AA831_1 | merT | *Phytobacter diazotrophicus* | Pd-PT3 | 2 | BNBJND_0100 | sp\|Q51769\|MERT_PSEFL | 99.138 | 116 | 1 | 0 | 1 | 116 | 1 | 116 | 4,95E-63 | 223 | 100 | sp\|Q51769\|MERT_PSEFL |
| 296_plasmid_AA831_1 | pcoA | *Phytobacter diazotrophicus* | Pd-PT3 | 2 | BNBJND_0141 | BAC0303\|pcoA\|sp\|Q47452\|PCOA_ECOLX | 100 | 605 | 0 | 0 | 1 | 605 | 1 | 605 | 0 | 1255 | 100 | BAC0303\|pcoA\|sp\|Q47452\|PCOA_ECOLX |
| 296_plasmid_AA831_1 | pcoB | *Phytobacter diazotrophicus* | Pd-PT3 | 2 | BNBJND_0140 | BAC0304\|pcoB\|sp\|Q47453\|PCOB_ECOLX | 99.662 | 296 | 1 | 0 | 3 | 298 | 1 | 296 | 0 | 608 | 99 | BAC0304\|pcoB\|sp\|Q47453\|PCOB_ECOLX |
| 296_plasmid_AA831_1 | pcoC | *Phytobacter diazotrophicus* | Pd-PT3 | 2 | BNBJND_0139 | BAC0305\|pcoC\|sp\|Q47454\|PCOC_ECOLX | 100 | 126 | 0 | 0 | 1 | 126 | 1 | 126 | 1,04E-75 | 256 | 100 | BAC0305\|pcoC\|sp\|Q47454\|PCOC_ECOLX |
| 296_plasmid_AA831_1 | pcoD | *Phytobacter diazotrophicus* | Pd-PT3 | 2 | BNBJND_0138 | BAC0306\|pcoD\|sp\|Q47455\|PCOD_ECOLX | 100 | 309 | 0 | 0 | 1 | 309 | 1 | 309 | 0 | 612 | 100 | BAC0306\|pcoD\|sp\|Q47455\|PCOD_ECOLX |
| 296_plasmid_AA831_1 | pcoE | *Phytobacter diazotrophicus* | Pd-PT3 | 2 | BNBJND_0135 | BAC0307\|pcoE\|sp\|Q47459\|PCOE_ECOLX | 90.972 | 144 | 13 | 0 | 1 | 144 | 1 | 144 | 1.94e-83 | 237 | 100 | BAC0307\|pcoE\|sp\|Q47459\|PCOE_ECOLX |
| 296_plasmid_AA831_1 | pcoR | *Phytobacter diazotrophicus* | Pd-PT3 | 2 | BNBJND_0137 | BAC0308\|pcoR\|sp\|Q47456\|PCOR_ECOLX | 100 | 226 | 0 | 0 | 1 | 226 | 1 | 226 | 6,75E-153 | 457 | 100 | BAC0308\|pcoR\|sp\|Q47456\|PCOR_ECOLX |
| 296_plasmid_AA831_1 | pcoS | *Phytobacter diazotrophicus* | Pd-PT3 | 2 | BNBJND_0136 | BAC0309\|pcoS\|sp\|Q47457\|PCOS_ECOLX | 98.712 | 466 | 6 | 0 | 1 | 466 | 1 | 466 | 0 | 945 | 100 | BAC0309\|pcoS\|sp\|Q47457\|PCOS_ECOLX |
| 296_plasmid_AA831_1 | silA | *Phytobacter diazotrophicus* | Pd-PT3 | 2 | BNBJND_0148 | BAC0341\|silA\|sp\|Q9ZHC9\|SILA_SALTM | 99.141 | 1048 | 9 | 0 | 1 | 1048 | 1 | 1048 | 0 | 2103 | 100 | BAC0341\|silA\|sp\|Q9ZHC9\|SILA_SALTM |
| 296_plasmid_AA831_1 | silB | *Phytobacter diazotrophicus* | Pd-PT3 | 2 | BNBJND_0149 | BAC0342\|silB\|sp\|Q9ZHD0\|SILB_SALTM | 96.047 | 430 | 17 | 0 | 1 | 430 | 1 | 430 | 0 | 857 | 100 | BAC0342\|silB\|sp\|Q9ZHD0\|SILB_SALTM |
| 296_plasmid_AA831_1 | silC | *Phytobacter diazotrophicus* | Pd-PT3 | 2 | BNBJND_0002 | BAC0343\|silC\|sp\|Q9ZHD2\|SILC_SALTM | 96.529 | 461 | 16 | 0 | 102 | 562 | 1 | 461 | 0 | 906 | 82 | BAC0343\|silC\|sp\|Q9ZHD2\|SILC_SALTM |
| 296_plasmid_AA831_1 | silC | *Phytobacter diazotrophicus* | Pd-PT3 | 2 | BNBJND_0151 | BAC0343\|silC\|sp\|Q9ZHD2\|SILC_SALTM | 96.529 | 461 | 16 | 0 | 102 | 562 | 1 | 461 | 0 | 906 | 82 | BAC0343\|silC\|sp\|Q9ZHD2\|SILC_SALTM |
| 296_plasmid_AA831_1 | silE | *Phytobacter diazotrophicus* | Pd-PT3 | 2 | BNBJND_0005 | BAC0344\|silE\|sp\|Q9Z4N3\|SILE_SALTM | 85.315 | 143 | 21 | 0 | 1 | 143 | 1 | 143 | 1,68E-72 | 249 | 100 | BAC0344\|silE\|sp\|Q9Z4N3\|SILE_SALTM |
| 296_plasmid_AA831_1 | silE | *Phytobacter diazotrophicus* | Pd-PT3 | 2 | BNBJND_0154 | BAC0344\|silE\|sp\|Q9Z4N3\|SILE_SALTM | 85.315 | 143 | 21 | 0 | 1 | 143 | 1 | 143 | 1,68E-72 | 249 | 100 | BAC0344\|silE\|sp\|Q9Z4N3\|SILE_SALTM |
| 296_plasmid_AA831_1 | silF | *Phytobacter diazotrophicus* | Pd-PT3 | 2 | BNBJND_0150 | tr\|R4WBT7\|R4WBT7_KLEPN | 97.436 | 117 | 3 | 0 | 1 | 117 | 1 | 117 | 1.37e-82 | 232 | 100 | tr\|R4WBT7\|R4WBT7_KLEPN |
| 296_plasmid_AA831_1 | silP | *Phytobacter diazotrophicus* | Pd-PT3 | 2 | BNBJND_0146 | BAC0346\|silP\|sp\|Q9ZHC7\|SILP_SALTM | 97.052 | 814 | 23 | 1 | 1 | 813 | 11 | 824 | 0 | 1610 | 100 | BAC0346\|silP\|sp\|Q9ZHC7\|SILP_SALTM |
| 296_plasmid_AA831_1 | silR | *Phytobacter diazotrophicus* | Pd-PT3 | 2 | BNBJND_0003 | BAC0347\|silR\|sp\|Q9ZHD3\|SILR_SALTM | 92.021 | 188 | 13 | 2 | 1 | 186 | 41 | 228 | 3,79E-106 | 340 | 100 | BAC0347\|silR\|sp\|Q9ZHD3\|SILR_SALTM |
| 296_plasmid_AA831_1 | silR | *Phytobacter diazotrophicus* | Pd-PT3 | 2 | BNBJND_0152 | BAC0347\|silR\|sp\|Q9ZHD3\|SILR_SALTM | 92.021 | 188 | 13 | 2 | 1 | 186 | 41 | 228 | 3,79E-106 | 340 | 100 | BAC0347\|silR\|sp\|Q9ZHD3\|SILR_SALTM |
| 296_plasmid_AA831_1 | silS | *Phytobacter diazotrophicus* | Pd-PT3 | 2 | BNBJND_0004 | BAC0348\|silS\|sp\|Q9ZHD4\|SILS_SALTM | 92.915 | 494 | 31 | 3 | 1 | 490 | 1 | 494 | 0 | 923 | 99 | BAC0348\|silS\|sp\|Q9ZHD4\|SILS_SALTM |

| | | | | | | | | | | | | | | | | | | |
|---|---|---|---|---|---|---|---|---|---|---|---|---|---|---|---|---|---|---|
| 296_plasmid_AA831_1 | silS | *Phytobacter diazotrophicus* | Pd-PT3 | 2 | BNBJND_0153 | BAC0348\|silS\|sp\|Q9ZHD4\|SILS_SALTM | 92.915 | 494 | 31 | 3 | 1 | 490 | 1 | 494 | 0 | 923 | 99 | BAC0348\|silS\|sp\|Q9ZHD4\|SILS_SALTM |
| 296_plasmid_AA831_2 | arsA | *Phytobacter diazotrophicus* | Pd-PT3 | 2 | LBAKFG_0007 | BAC0030\|arsA\|sp\|P52145\|ARSA2_ECOLX | 98.971 | 583 | 6 | 0 | 1 | 583 | 1 | 583 | 0 | 1177 | 100 | BAC0030\|arsA\|sp\|P52145\|ARSA2_ECOLX |
| 296_plasmid_AA831_2 | arsB | | | | LBAKFG_0008 | BAC0576\|arsB\|sp\|P52146\|ARSB2_ECOLX | 99.534 | 429 | 2 | 0 | 1 | 429 | 1 | 429 | 0 | 822 | 100 | BAC0576\|arsB\|sp\|P52146\|ARSB2_ECOLX |
| 296_plasmid_AA831_2 | arsB | *Phytobacter diazotrophicus* | Pd-PT3 | 2 | LBAKFG_0069 | BAC0577\|arsB\|sp\|P74985\|ARSB_YEREN | 90.676 | 429 | 40 | 0 | 27 | 455 | 1 | 429 | 0 | 762 | 94 | BAC0577\|arsB\|sp\|P74985\|ARSB_YEREN |
| 296_plasmid_AA831_2 | arsC | *Phytobacter diazotrophicus* | Pd-PT3 | 2 | LBAKFG_0009 | BAC0583\|arsC\|sp\|P52147\|ARSC2_ECOLX | 99.291 | 141 | 1 | 0 | 1 | 141 | 1 | 141 | 1.43e-102 | 285 | 100 | BAC0583\|arsC\|sp\|P52147\|ARSC2_ECOLX |
| 296_plasmid_AA831_2 | arsC | *Phytobacter diazotrophicus* | Pd-PT3 | 2 | LBAKFG_0070 | BAC0584\|arsC\|sp\|O50595\|ARSC_ACIMA | 85.106 | 141 | 21 | 0 | 1 | 141 | 1 | 141 | 2.38e-93 | 261 | 100 | BAC0584\|arsC\|sp\|O50595\|ARSC_ACIMA |
| 296_plasmid_AA831_2 | arsD | *Phytobacter diazotrophicus* | Pd-PT3 | 2 | LBAKFG_0006 | BAC0587\|arsD\|sp\|P52148\|ARSD2_ECOLX | 98.333 | 120 | 2 | 0 | 1 | 120 | 1 | 120 | 1,76E-71 | 245 | 100 | BAC0587\|arsD\|sp\|P52148\|ARSD2_ECOLX |
| 296_plasmid_AA831_2 | arsH | *Phytobacter diazotrophicus* | Pd-PT3 | 2 | LBAKFG_0067 | BAC0034\|arsH\|tr\|E8PS81\|E8PS81_YERPE | 91.379 | 232 | 20 | 0 | 1 | 232 | 1 | 232 | 6.52e-163 | 445 | 100 | BAC0034\|arsH\|tr\|E8PS81\|E8PS81_YERPE |
| 296_plasmid_AA831_2 | arsR | *Phytobacter diazotrophicus* | Pd-PT3 | 2 | LBAKFG_0005 | BAC0591\|arsR\|sp\|P52144\|ARSR2_ECOLX | 100 | 117 | 0 | 0 | 1 | 117 | 1 | 117 | 2.09e-84 | 237 | 100 | BAC0591\|arsR\|sp\|P52144\|ARSR2_ECOLX |
| 296_plasmid_AA831_2 | arsR | *Phytobacter diazotrophicus* | Pd-PT3 | 2 | LBAKFG_0068 | BAC0588\|arsR\|tr\|P74986\|P74986_YEREN | 83.168 | 101 | 16 | 1 | 1 | 100 | 1 | 101 | 2.19e-60 | 176 | 94 | BAC0588\|arsR\|tr\|P74986\|P74986_YEREN |
| 296_plasmid_AA831_2 | merA | *Phytobacter diazotrophicus* | Pd-PT3 | 2 | LBAKFG_0019 | sp\|Q51772\|MERA_PSEFL | 99.635 | 548 | 2 | 0 | 1 | 548 | 1 | 548 | 0 | 1105 | 100 | sp\|Q51772\|MERA_PSEFL |
| 296_plasmid_AA831_2 | merA | *Phytobacter diazotrophicus* | Pd-PT3 | 2 | LBAKFG_0046 | sp\|Q51772\|MERA_PSEFL | 99.635 | 548 | 2 | 0 | 1 | 548 | 1 | 548 | 0 | 1105 | 100 | sp\|Q51772\|MERA_PSEFL |
| 296_plasmid_AA831_2 | merD | *Phytobacter diazotrophicus* | Pd-PT3 | 2 | LBAKFG_0018 | BAC0666\|merD\|tr\|O66018\|O66018_PSEST | 98.347 | 121 | 2 | 0 | 1 | 121 | 1 | 121 | 8.27e-83 | 233 | 100 | BAC0666\|merD\|tr\|O66018\|O66018_PSEST |
| 296_plasmid_AA831_2 | merD | *Phytobacter diazotrophicus* | Pd-PT3 | 2 | LBAKFG_0047 | BAC0666\|merD\|tr\|O66018\|O66018_PSEST | 98.347 | 121 | 2 | 0 | 1 | 121 | 1 | 121 | 8.27e-83 | 233 | 100 | BAC0666\|merD\|tr\|O66018\|O66018_PSEST |
| 296_plasmid_AA831_2 | merE | *Phytobacter diazotrophicus* | Pd-PT3 | 2 | LBAKFG_0017 | BAC0672\|merE\|tr\|Q79BE4\|Q79BE4_PSEST | 98.718 | 78 | 1 | 0 | 1 | 78 | 1 | 78 | 2.82e-53 | 155 | 100 | BAC0672\|merE\|tr\|Q79BE4\|Q79BE4_PSEST |
| 296_plasmid_AA831_2 | merE | *Phytobacter diazotrophicus* | Pd-PT3 | 2 | LBAKFG_0048 | BAC0672\|merE\|tr\|Q79BE4\|Q79BE4_PSEST | 98.718 | 78 | 1 | 0 | 1 | 78 | 1 | 78 | 2.82e-53 | 155 | 100 | BAC0672\|merE\|tr\|Q79BE4\|Q79BE4_PSEST |
| 296_plasmid_AA831_2 | merF | *Phytobacter diazotrophicus* | Pd-PT3 | 2 | LBAKFG_0020 | BAC0228\|merF\|tr\|Q2QCN0\|Q2QCN0_9PSED | 100 | 81 | 0 | 0 | 1 | 81 | 1 | 81 | 8,24E-40 | 159 | 100 | BAC0228\|merF\|tr\|Q2QCN0\|Q2QCN0_9PSED |
| 296_plasmid_AA831_2 | merF | *Phytobacter diazotrophicus* | Pd-PT3 | 2 | LBAKFG_0045 | BAC0228\|merF\|tr\|Q2QCN0\|Q2QCN0_9PSED | 100 | 81 | 0 | 0 | 1 | 81 | 1 | 81 | 8,24E-40 | 159 | 100 | BAC0228\|merF\|tr\|Q2QCN0\|Q2QCN0_9PSED |
| 296_plasmid_AA831_2 | merP | *Phytobacter diazotrophicus* | Pd-PT3 | 2 | LBAKFG_0021 | sp\|Q51770\|MERP_PSEFL | 100 | 91 | 0 | 0 | 1 | 91 | 1 | 91 | 4.01e-62 | 179 | 100 | sp\|Q51770\|MERP_PSEFL |
| 296_plasmid_AA831_2 | merP | *Phytobacter diazotrophicus* | Pd-PT3 | 2 | LBAKFG_0044 | sp\|Q51770\|MERP_PSEFL | 100 | 91 | 0 | 0 | 1 | 91 | 1 | 91 | 4.01e-62 | 179 | 100 | sp\|Q51770\|MERP_PSEFL |
| 296_plasmid_AA831_2 | merR2 | *Phytobacter diazotrophicus* | Pd-PT3 | 2 | LBAKFG_0023 | BAC0688\|merR2\|tr\|Q79B70\|Q79B70_PSEST | 94.444 | 144 | 8 | 0 | 1 | 144 | 1 | 144 | 1,18E-85 | 283 | 100 | BAC0688\|merR2\|tr\|Q79B70\|Q79B70_PSEST |
| 296_plasmid_AA831_2 | merR2 | *Phytobacter diazotrophicus* | Pd-PT3 | 2 | LBAKFG_0042 | BAC0688\|merR2\|tr\|Q79B70\|Q79B70_PSEST | 94.444 | 144 | 8 | 0 | 1 | 144 | 1 | 144 | 1,18E-85 | 283 | 100 | BAC0688\|merR2\|tr\|Q79B70\|Q79B70_PSEST |
| 296_plasmid_AA831_2 | merT | *Phytobacter diazotrophicus* | Pd-PT3 | 2 | LBAKFG_0022 | sp\|Q51769\|MERT_PSEFL | 99.138 | 116 | 1 | 0 | 1 | 116 | 1 | 116 | 4,95E-63 | 223 | 100 | sp\|Q51769\|MERT_PSEFL |
| 296_plasmid_AA831_2 | merT | *Phytobacter diazotrophicus* | Pd-PT3 | 2 | LBAKFG_0043 | sp\|Q51769\|MERT_PSEFL | 99.138 | 116 | 1 | 0 | 1 | 116 | 1 | 116 | 4,95E-63 | 223 | 100 | sp\|Q51769\|MERT_PSEFL |
| 296_plasmid_AA831_2 | pcoA | *Phytobacter diazotrophicus* | Pd-PT3 | 2 | LBAKFG_0086 | BAC0303\|pcoA\|sp\|Q47452\|PCOA_ECOLX | 100 | 605 | 0 | 0 | 1 | 605 | 1 | 605 | 0 | 1255 | 100 | BAC0303\|pcoA\|sp\|Q47452\|PCOA_ECOLX |
| 296_plasmid_AA831_2 | pcoB | *Phytobacter diazotrophicus* | Pd-PT3 | 2 | LBAKFG_0085 | BAC0304\|pcoB\|sp\|Q47453\|PCOB_ECOLX | 99.662 | 296 | 1 | 0 | 3 | 298 | 1 | 296 | 0 | 608 | 99 | BAC0304\|pcoB\|sp\|Q47453\|PCOB_ECOLX |
| 296_plasmid_AA831_2 | pcoC | *Phytobacter diazotrophicus* | Pd-PT3 | 2 | LBAKFG_0084 | BAC0305\|pcoC\|sp\|Q47454\|PCOC_ECOLX | 100 | 126 | 0 | 0 | 1 | 126 | 1 | 126 | 1,04E-75 | 256 | 100 | BAC0305\|pcoC\|sp\|Q47454\|PCOC_ECOLX |
| 296_plasmid_AA831_2 | pcoD | *Phytobacter diazotrophicus* | Pd-PT3 | 2 | LBAKFG_0083 | BAC0306\|pcoD\|sp\|Q47455\|PCOD_ECOLX | 100 | 309 | 0 | 0 | 1 | 309 | 1 | 309 | 0 | 612 | 100 | BAC0306\|pcoD\|sp\|Q47455\|PCOD_ECOLX |
| 296_plasmid_AA831_2 | pcoE | *Phytobacter diazotrophicus* | Pd-PT3 | 2 | LBAKFG_0080 | BAC0307\|pcoE\|sp\|Q47459\|PCOE_ECOLX | 90.972 | 144 | 13 | 0 | 1 | 144 | 1 | 144 | 1.94e-83 | 237 | 100 | BAC0307\|pcoE\|sp\|Q47459\|PCOE_ECOLX |
| 296_plasmid_AA831_2 | pcoR | *Phytobacter diazotrophicus* | Pd-PT3 | 2 | LBAKFG_0082 | BAC0308\|pcoR\|sp\|Q47456\|PCOR_ECOLX | 100 | 226 | 0 | 0 | 1 | 226 | 1 | 226 | 6,75E-153 | 457 | 100 | BAC0308\|pcoR\|sp\|Q47456\|PCOR_ECOLX |
| 296_plasmid_AA831_2 | pcoS | *Phytobacter diazotrophicus* | Pd-PT3 | 2 | LBAKFG_0081 | BAC0309\|pcoS\|sp\|Q47457\|PCOS_ECOLX | 98.712 | 466 | 6 | 0 | 1 | 466 | 1 | 466 | 0 | 945 | 100 | BAC0309\|pcoS\|sp\|Q47457\|PCOS_ECOLX |
| 296_plasmid_AA831_2 | silA | *Phytobacter diazotrophicus* | Pd-PT3 | 2 | LBAKFG_0093 | BAC0341\|silA\|sp\|Q9ZHC9\|SILA_SALTM | 99.141 | 1048 | 9 | 0 | 1 | 1048 | 1 | 1048 | 0 | 2103 | 100 | BAC0341\|silA\|sp\|Q9ZHC9\|SILA_SALTM |
| 296_plasmid_AA831_2 | silB | *Phytobacter diazotrophicus* | Pd-PT3 | 2 | LBAKFG_0094 | BAC0342\|silB\|sp\|Q9ZHD0\|SILB_SALTM | 96.047 | 430 | 17 | 0 | 1 | 430 | 1 | 430 | 0 | 857 | 100 | BAC0342\|silB\|sp\|Q9ZHD0\|SILB_SALTM |
| 296_plasmid_AA831_2 | silC | *Phytobacter diazotrophicus* | Pd-PT3 | 2 | LBAKFG_0096 | BAC0343\|silC\|sp\|Q9ZHD2\|SILC_SALTM | 96.529 | 461 | 16 | 0 | 102 | 562 | 1 | 461 | 0 | 906 | 82 | BAC0343\|silC\|sp\|Q9ZHD2\|SILC_SALTM |
| 296_plasmid_AA831_2 | silE | *Phytobacter diazotrophicus* | Pd-PT3 | 2 | LBAKFG_0099 | BAC0344\|silE\|sp\|Q9Z4N3\|SILE_SALTM | 85.315 | 143 | 21 | 0 | 1 | 143 | 1 | 143 | 1,68E-72 | 249 | 100 | BAC0344\|silE\|sp\|Q9Z4N3\|SILE_SALTM |
| 296_plasmid_AA831_2 | silF | *Phytobacter diazotrophicus* | Pd-PT3 | 2 | LBAKFG_0095 | tr\|R4WBT7\|R4WBT7_KLEPN | 97.436 | 117 | 3 | 0 | 1 | 117 | 1 | 117 | 1.37e-82 | 232 | 100 | tr\|R4WBT7\|R4WBT7_KLEPN |
| 296_plasmid_AA831_2 | silP | *Phytobacter diazotrophicus* | Pd-PT3 | 2 | LBAKFG_0091 | BAC0346\|silP\|sp\|Q9ZHC7\|SILP_SALTM | 97.052 | 814 | 23 | 1 | 1 | 813 | 11 | 824 | 0 | 1610 | 100 | BAC0346\|silP\|sp\|Q9ZHC7\|SILP_SALTM |
| 296_plasmid_AA831_2 | silR | *Phytobacter diazotrophicus* | Pd-PT3 | 2 | LBAKFG_0097 | BAC0347\|silR\|sp\|Q9ZHD3\|SILR_SALTM | 92.021 | 188 | 13 | 2 | 1 | 186 | 41 | 228 | 3,79E-106 | 340 | 100 | BAC0347\|silR\|sp\|Q9ZHD3\|SILR_SALTM |
| 296_plasmid_AA831_2 | silS | *Phytobacter diazotrophicus* | Pd-PT3 | 2 | LBAKFG_0098 | BAC0348\|silS\|sp\|Q9ZHD4\|SILS_SALTM | 92.915 | 494 | 31 | 3 | 1 | 490 | 1 | 494 | 0 | 923 | 99 | BAC0348\|silS\|sp\|Q9ZHD4\|SILS_SALTM |
| 3234_plasmid_0 | merA | *Phytobacter diazotrophicus* | Pd-PT1 | 1 | ALAAGG_0008 | sp\|P94702\|MERA_ENTAG | 99.465 | 561 | 3 | 0 | 1 | 561 | 1 | 561 | 0 | 1131 | 100 | sp\|P94702\|MERA_ENTAG |
| 3234_plasmid_0 | merC | *Phytobacter diazotrophicus* | Pd-PT1 | 1 | ALAAGG_0009 | BAC0664\|merC\|tr\|O66048\|O66048_PSEST | 80.142 | 141 | 28 | 0 | 1 | 141 | 1 | 141 | 2,01E-63 | 226 | 100 | BAC0664\|merC\|tr\|O66048\|O66048_PSEST |
| 3234_plasmid_0 | merD | *Phytobacter diazotrophicus* | Pd-PT1 | 1 | ALAAGG_0007 | sp\|P0A2Q7\|MERD_ENTAG | 100 | 121 | 0 | 0 | 1 | 121 | 1 | 121 | 1.72e-83 | 235 | 100 | sp\|P0A2Q7\|MERD_ENTAG |
| 3234_plasmid_0 | merE | *Phytobacter diazotrophicus* | Pd-PT1 | 1 | ALAAGG_0006 | BAC0672\|merE\|tr\|Q79BE4\|Q79BE4_PSEST | 96.154 | 78 | 3 | 0 | 1 | 78 | 1 | 78 | 2,00E-51 | 150 | 100 | BAC0672\|merE\|tr\|Q79BE4\|Q79BE4_PSEST |
| 3234_plasmid_0 | merP | *Phytobacter diazotrophicus* | Pd-PT1 | 1 | ALAAGG_0010 | sp\|P0A218\|MERP_ENTCL | 100 | 91 | 0 | 0 | 1 | 91 | 1 | 91 | 9,90E-49 | 182 | 100 | sp\|P0A218\|MERP_ENTCL |
| 3234_plasmid_0 | merR | *Phytobacter diazotrophicus* | Pd-PT1 | 1 | ALAAGG_0012 | BAC0689\|merR\|tr\|Q934S8\|Q934S8_THIFE | 88.742 | 151 | 17 | 0 | 1 | 151 | 1 | 151 | 1.76e-98 | 275 | 100 | BAC0689\|merR\|tr\|Q934S8\|Q934S8_THIFE |
| 3234_plasmid_0 | merT | *Phytobacter diazotrophicus* | Pd-PT1 | 1 | ALAAGG_0011 | sp\|P94700\|MERT_ENTAG | 100 | 120 | 0 | 0 | 2 | 121 | 7 | 126 | 2.75e-84 | 237 | 99 | sp\|P94700\|MERT_ENTAG |
| 3234_plasmid_0 | qacEdelta1 | *Phytobacter diazotrophicus* | Pd-PT1 | 1 | ALAAGG_0068 | BAC0323\|qacEdelta1\|tr\|Q7BQY4\|Q7BQY4_P | 100 | 115 | 0 | 0 | 1 | 115 | 1 | 115 | 2,07E-61 | 219 | 100 | BAC0323\|qacEdelta1\|tr\|Q7BQY4\|Q7BQY4_PS |
| 3234_chromosome | acrA | *Phytobacter diazotrophicus* | Pd-PT1 | | KJOPJP_04016 | BAC0005\|acrA\|sp\|P0AE06\|ACRA_ECOLI | 84.171 | 398 | 62 | 1 | 1 | 398 | 1 | 397 | 0 | 642 | 100 | BAC0005\|acrA\|sp\|P0AE06\|ACRA_ECOLI |
| 3234_chromosome | acrB | *Phytobacter diazotrophicus* | Pd-PT1 | | KJOPJP_04015 | BAC0006\|acrB\|sp\|P31224\|ACRB_ECOLI | 89.228 | 1049 | 113 | 0 | 1 | 1049 | 1 | 1049 | 0 | 1907 | 100 | BAC0006\|acrB\|sp\|P31224\|ACRB_ECOLI |
| 3234_chromosome | acrD | *Phytobacter diazotrophicus* | Pd-PT1 | | KJOPJP_03432 | BAC0563\|acrD\|tr\|Q8ZN77\|Q8ZN77_SALTY | 90.725 | 1035 | 96 | 0 | 1 | 1035 | 1 | 1035 | 0 | 1945 | 99 | BAC0563\|acrD\|tr\|Q8ZN77\|Q8ZN77_SALTY |
| 3234_chromosome | actP/yjcG | *Phytobacter diazotrophicus* | Pd-PT1 | | KJOPJP_04116 | BAC0564\|actP/yjcG\|sp\|P32705\|ACTP_ECOL | 90.71 | 549 | 51 | 0 | 1 | 549 | 1 | 549 | 0 | 1009 | 100 | BAC0564\|actP/yjcG\|sp\|P32705\|ACTP_ECOLI |
| 3234_chromosome | arsB | *Phytobacter diazotrophicus* | Pd-PT1 | | KJOPJP_03069 | BAC0577\|arsB\|sp\|P74985\|ARSB_YEREN | 90.443 | 429 | 41 | 0 | 1 | 429 | 1 | 429 | 0 | 769 | 100 | BAC0577\|arsB\|sp\|P74985\|ARSB_YEREN |
| 3234_chromosome | arsC | *Phytobacter diazotrophicus* | Pd-PT1 | | KJOPJP_03070 | BAC0584\|arsC\|sp\|O50595\|ARSC_ACIMA | 83.688 | 141 | 23 | 0 | 1 | 141 | 1 | 141 | 3,01E-75 | 256 | 100 | BAC0584\|arsC\|sp\|O50595\|ARSC_ACIMA |
| 3234_chromosome | arsC | *Phytobacter diazotrophicus* | Pd-PT1 | | KJOPJP_05408 | BAC0584\|arsC\|sp\|O50595\|ARSC_ACIMA | 92.199 | 141 | 11 | 0 | 1 | 141 | 1 | 141 | 3,26E-80 | 269 | 100 | BAC0584\|arsC\|sp\|O50595\|ARSC_ACIMA |
| 3234_chromosome | arsH | *Phytobacter diazotrophicus* | Pd-PT1 | | KJOPJP_03067 | BAC0034\|arsH\|tr\|E8PS81\|E8PS81_YERPE | 92.241 | 232 | 18 | 0 | 1 | 232 | 1 | 232 | 7,10E-150 | 450 | 100 | BAC0034\|arsH\|tr\|E8PS81\|E8PS81_YERPE |
| 3234_chromosome | arsR | *Phytobacter diazotrophicus* | Pd-PT1 | | KJOPJP_03068 | BAC0588\|arsR\|tr\|P74986\|P74986_YEREN | 82.178 | 101 | 17 | 1 | 1 | 100 | 1 | 101 | 9.43e-59 | 172 | 94 | BAC0588\|arsR\|tr\|P74986\|P74986_YEREN |
| 3234_chromosome | baeR | *Phytobacter diazotrophicus* | Pd-PT1 | | KJOPJP_00588 | BAC0039\|baeR\|sp\|P69228\|BAER_ECOLI | 93.75 | 240 | 15 | 0 | 1 | 240 | 1 | 240 | 7,63E-154 | 461 | 100 | BAC0039\|baeR\|sp\|P69228\|BAER_ECOLI |
| 3234_chromosome | bcr | *Phytobacter diazotrophicus* | Pd-PT1 | | KJOPJP_00979 | BAC0041\|bcr\|sp\|P28246\|BCR_ECOLI | 85.859 | 396 | 56 | 0 | 1 | 396 | 1 | 396 | 0 | 662 | 99 | BAC0041\|bcr\|sp\|P28246\|BCR_ECOLI |
| 3234_chromosome | bhsA/ycfR/com | *Phytobacter diazotrophicus* | Pd-PT1 | | KJOPJP_00350 | BAC0049\|bhsA/ycfR/comC\|sp\|P0AB40\|BHSA | 81.176 | 85 | 16 | 0 | 1 | 85 | 1 | 85 | 2,21E-31 | 141 | 100 | BAC0049\|bhsA/ycfR/comC\|sp\|P0AB40\|BHSA_ |
| 3234_chromosome | copA | *Phytobacter diazotrophicus* | Pd-PT1 | | KJOPJP_02017 | BAC0725\|copA\|sp\|Q59385\|COPA_ECOLI | 85.252 | 834 | 122 | 1 | 1 | 833 | 1 | 834 | 0 | 1394 | 100 | BAC0725\|copA\|sp\|Q59385\|COPA_ECOLI |
| 3234_chromosome | corA | *Phytobacter diazotrophicus* | Pd-PT1 | | KJOPJP_00044 | BAC0641\|corA\|sp\|P0A2R8\|CORA_SALTY | 95.253 | 316 | 15 | 0 | 1 | 316 | 1 | 316 | 0 | 616 | 100 | BAC0641\|corA\|sp\|P0A2R8\|CORA_SALTY |
| 3234_chromosome | corC | *Phytobacter diazotrophicus* | Pd-PT1 | | KJOPJP_01354 | BAC0088\|corC\|sp\|P0A2L3\|CORC_SALTY | 93.836 | 292 | 17 | 1 | 1 | 291 | 1 | 292 | 0 | 529 | 100 | BAC0088\|corC\|sp\|P0A2L3\|CORC_SALTY |
| 3234_chromosome | corD | *Phytobacter diazotrophicus* | Pd-PT1 | | KJOPJP_03173 | BAC0644\|corD\|sp\|Q56017\|APAG_SALTY | 84.8 | 125 | 19 | 0 | 1 | 125 | 1 | 125 | 2.34e-77 | 220 | 100 | BAC0644\|corD\|sp\|Q56017\|APAG_SALTY |
| 3234_chromosome | cpxA | *Phytobacter diazotrophicus* | Pd-PT1 | | KJOPJP_02642 | BAC0532\|cpxA\|tr\|C4WZK5\|C4WZK5_KLEPN | 94.53 | 457 | 25 | 0 | 1 | 457 | 1 | 457 | 0 | 822 | 100 | BAC0532\|cpxA\|tr\|C4WZK5\|C4WZK5_KLEPN |
| 3234_chromosome | cpxR | *Phytobacter diazotrophicus* | Pd-PT1 | | KJOPJP_02641 | BAC0533\|cpxR\|tr\|C4WZK6\|C4WZK6_KLEPN | 96.121 | 232 | 9 | 0 | 1 | 232 | 1 | 232 | 4.62e-155 | 425 | 100 | BAC0533\|cpxR\|tr\|C4WZK6\|C4WZK6_KLEPN |
| 3234_chromosome | cueR/ybbI | *Phytobacter diazotrophicus* | Pd-PT1 | | KJOPJP_02059 | BAC0105\|cueR/ybbI\|sp\|P0A9G4\|CUER_ECO | 84.328 | 134 | 21 | 0 | 1 | 134 | 1 | 134 | 2.71e-86 | 243 | 97 | BAC0105\|cueR/ybbI\|sp\|P0A9G4\|CUER_ECOL |
| 3234_chromosome | cutA | *Phytobacter diazotrophicus* | Pd-PT1 | | KJOPJP_02408 | BAC0113\|cutA\|sp\|P69488\|CUTA_ECOLI | 80.392 | 102 | 20 | 0 | 6 | 107 | 11 | 112 | 8.94e-61 | 177 | 95 | BAC0113\|cutA\|sp\|P69488\|CUTA_ECOLI |
| 3234_chromosome | cutE/lnt | *Phytobacter diazotrophicus* | Pd-PT1 | | KJOPJP_01353 | BAC0115\|cutE/lnt\|sp\|P23930\|LNT_ECOLI | 83.398 | 512 | 85 | 0 | 1 | 512 | 1 | 512 | 0 | 882 | 100 | BAC0115\|cutE/lnt\|sp\|P23930\|LNT_ECOLI |
| 3234_chromosome | dsbA | *Phytobacter diazotrophicus* | Pd-PT1 | | KJOPJP_02702 | BAC0136\|dsbA\|sp\|P0AEG4\|DSBA_ECOLI | 80.769 | 208 | 39 | 1 | 1 | 207 | 1 | 208 | 3,51E-114 | 360 | 100 | BAC0136\|dsbA\|sp\|P0AEG4\|DSBA_ECOLI |
| 3234_chromosome | dsbB | *Phytobacter diazotrophicus* | Pd-PT1 | | KJOPJP_02442 | BAC0137\|dsbB\|sp\|P0A6M2\|DSBB_ECOLI | 82.955 | 176 | 30 | 0 | 1 | 176 | 1 | 176 | 1.18e-112 | 313 | 100 | BAC0137\|dsbB\|sp\|P0A6M2\|DSBB_ECOLI |
| 3234_chromosome | dsbC | *Phytobacter diazotrophicus* | Pd-PT1 | | KJOPJP_05204 | BAC0138\|dsbC\|sp\|P0AEG6\|DSBC_ECOLI | 82.278 | 237 | 41 | 1 | 1 | 237 | 1 | 236 | 5,42E-135 | 412 | 100 | BAC0138\|dsbC\|sp\|P0AEG6\|DSBC_ECOLI |
| 3234_chromosome | emmdR | *Phytobacter diazotrophicus* | Pd-PT1 | | KJOPJP_04262 | BAC0146\|emmdR\|tr\|D5CJ69\|D5CJ69_ENTC | 89.542 | 459 | 48 | 0 | 1 | 459 | 1 | 459 | 0 | 825 | 99 | BAC0146\|emmdR\|tr\|D5CJ69\|D5CJ69_ENTCC |
| 3234_chromosome | emrA | *Phytobacter diazotrophicus* | Pd-PT1 | | KJOPJP_02537 | BAC0147\|emrA\|sp\|P27303\|EMRA_ECOLI | 83.077 | 390 | 66 | 0 | 1 | 390 | 1 | 390 | 0 | 659 | 100 | BAC0147\|emrA\|sp\|P27303\|EMRA_ECOLI |
| 3234_chromosome | emrB | *Phytobacter diazotrophicus* | Pd-PT1 | | KJOPJP_02536 | BAC0148\|emrB\|sp\|P0AEJ0\|EMRB_ECOLI | 94.024 | 502 | 30 | 0 | 1 | 502 | 1 | 502 | 0 | 939 | 98 | BAC0148\|emrB\|sp\|P0AEJ0\|EMRB_ECOLI |
| 3234_chromosome | emrD | *Phytobacter diazotrophicus* | Pd-PT1 | | KJOPJP_01056 | BAC0149\|emrD\|sp\|P31442\|EMRD_ECOLI | 82.308 | 390 | 69 | 0 | 1 | 390 | 1 | 390 | 0 | 566 | 94 | BAC0149\|emrD\|sp\|P31442\|EMRD_ECOLI |
| 3234_chromosome | emrR | *Phytobacter diazotrophicus* | Pd-PT1 | | KJOPJP_02538 | BAC0559\|emrR\|sp\|P0ACR9\|MPRA_ECOLI | 91.429 | 175 | 15 | 0 | 1 | 175 | 1 | 175 | 1,52E-105 | 335 | 99 | BAC0559\|emrR\|sp\|P0ACR9\|MPRA_ECOLI |
| 3234_chromosome | fabI | *Phytobacter diazotrophicus* | Pd-PT1 | | KJOPJP_00497 | BAC0156\|fabI\|sp\|P0AEK4\|FABI_ECOLI | 93.893 | 262 | 16 | 0 | 1 | 262 | 1 | 262 | 0 | 510 | 100 | BAC0156\|fabI\|sp\|P0AEK4\|FABI_ECOLI |
| 3234_chromosome | fieF/yiip | *Phytobacter diazotrophicus* | Pd-PT1 | | KJOPJP_02639 | BAC0167\|fieF/yiip\|sp\|P69380\|FIEF_ECOLI | 88.356 | 292 | 34 | 0 | 1 | 292 | 1 | 292 | 0 | 516 | 99 | BAC0167\|fieF/yiip\|sp\|P69380\|FIEF_ECOLI |
| 3234_chromosome | glpF | *Phytobacter diazotrophicus* | Pd-PT1 | | KJOPJP_02626 | BAC0181\|glpF\|sp\|P0AER0\|GLPF_ECOLI | 89.362 | 282 | 29 | 1 | 1 | 282 | 1 | 281 | 0 | 515 | 100 | BAC0181\|glpF\|sp\|P0AER0\|GLPF_ECOLI |
| 3234_chromosome | ibpA | *Phytobacter diazotrophicus* | Pd-PT1 | | KJOPJP_01066 | BAC0194\|ibpA\|sp\|P0C054\|IBPA_ECOLI | 94.161 | 137 | 8 | 0 | 1 | 137 | 1 | 137 | 9,34E-80 | 265 | 100 | BAC0194\|ibpA\|sp\|P0C054\|IBPA_ECOLI |
| 3234_chromosome | ibpB | *Phytobacter diazotrophicus* | Pd-PT1 | | KJOPJP_01065 | BAC0195\|ibpB\|sp\|P0C058\|IBPB_ECOLI | 80.986 | 142 | 27 | 0 | 1 | 142 | 1 | 142 | 2,54E-70 | 244 | 100 | BAC0195\|ibpB\|sp\|P0C058\|IBPB_ECOLI |
| 3234_chromosome | iclR | *Phytobacter diazotrophicus* | Pd-PT1 | | KJOPJP_04044 | BAC0196\|iclR\|sp\|P16528\|ICLR_ECOLI | 87.591 | 274 | 34 | 0 | 1 | 274 | 1 | 274 | 0 | 497 | 99 | BAC0196\|iclR\|sp\|P16528\|ICLR_ECOLI |
| 3234_chromosome | kexD | *Phytobacter diazotrophicus* | Pd-PT1 | | KJOPJP_02880 | BAC0492\|kexD\|tr\|A6TA71\|A6TA71_KLEP7 | 85.921 | 1037 | 146 | 0 | 1 | 1037 | 1 | 1037 | 0 | 1835 | 99 | BAC0492\|kexD\|tr\|A6TA71\|A6TA71_KLEP7 |
| 3234_chromosome | kpnE | *Phytobacter diazotrophicus* | Pd-PT1 | | KJOPJP_05428 | BAC0476\|kpnE\|tr\|C4X7Z3\|C4X7Z3_KLEPN | 81.667 | 120 | 22 | 0 | 1 | 120 | 1 | 120 | 1.63e-65 | 189 | 100 | BAC0476\|kpnE\|tr\|C4X7Z3\|C4X7Z3_KLEPN |
| 3234_chromosome | kpnF | *Phytobacter diazotrophicus* | Pd-PT1 | | KJOPJP_05429 | BAC0477\|kpnF\|tr\|C4X7Z4\|C4X7Z4_KLEPN | 83.486 | 109 | 18 | 0 | 1 | 109 | 1 | 109 | 6.4e-63 | 182 | 100 | BAC0477\|kpnF\|tr\|C4X7Z4\|C4X7Z4_KLEPN |
| 3234_chromosome | kpnO | *Phytobacter diazotrophicus* | Pd-PT1 | | KJOPJP_00998 | BAC0529\|kpnO\|tr\|C4XBC3\|C4XBC3_KLEPN | 82.4 | 375 | 54 | 3 | 1 | 373 | 1 | 365 | 0 | 606 | 100 | BAC0529\|kpnO\|tr\|C4XBC3\|C4XBC3_KLEPN |
| 3234_chromosome | marA | *Phytobacter diazotrophicus* | Pd-PT1 | | KJOPJP_01696 | BAC0560\|marA\|sp\|P0ACH5\|MARA_ECOLI | 92.126 | 127 | 10 | 0 | 1 | 127 | 1 | 127 | 2,63E-71 | 245 | 100 | BAC0560\|marA\|sp\|P0ACH5\|MARA_ECOLI |
| 3234_chromosome | marR | *Phytobacter diazotrophicus* | Pd-PT1 | | KJOPJP_01695 | BAC0561\|marR\|sp\|P27245\|MARR_ECOLI | 86.806 | 144 | 19 | 0 | 11 | 154 | 1 | 144 | 8.17e-94 | 263 | 94 | BAC0561\|marR\|sp\|P27245\|MARR_ECOLI |
| 3234_chromosome | mdfA/cmr | *Phytobacter diazotrophicus* | Pd-PT1 | | KJOPJP_00090 | BAC0208\|mdfA/cmr\|sp\|P0AEY8\|MDFA_ECO | 87.286 | 409 | 52 | 0 | 1 | 409 | 1 | 409 | 0 | 716 | 99 | BAC0208\|mdfA/cmr\|sp\|P0AEY8\|MDFA_ECOL |
| 3234_chromosome | mdtB/yegN | *Phytobacter diazotrophicus* | Pd-PT1 | | KJOPJP_00592 | BAC0211\|mdtB/yegN\|sp\|P76398\|MDTB_ECO | 90.192 | 1040 | 102 | 0 | 1 | 1040 | 1 | 1040 | 0 | 1837 | 100 | BAC0211\|mdtB/yegN\|sp\|P76398\|MDTB_ECOL |
| 3234_chromosome | mdtC/yegO | *Phytobacter diazotrophicus* | Pd-PT1 | | KJOPJP_00591 | BAC0212\|mdtC/yegO\|sp\|P76399\|MDTC_EC | 89.561 | 1025 | 107 | 0 | 1 | 1025 | 1 | 1025 | 0 | 1819 | 100 | BAC0212\|mdtC/yegO\|sp\|P76399\|MDTC_ECO |

| | | | | | | | | | | | | | | | | | |
|---|---|---|---|---|---|---|---|---|---|---|---|---|---|---|---|---|---|
| 3234_chromosome | mdtG/yceE | *Phytobacter diazotrophicus* | Pd-PT1 | KJOPJP_00413 | BAC0215\|mdtG/yceE\|sp\|P25744\|MDTG_ECO | 83.168 | 404 | 68 | 0 | 2 | 405 | 5 | 408 | 0 | 660 | 99 | BAC0215\|mdtG/yceE\|sp\|P25744\|MDTG_ECO |
| 3234_chromosome | mdtK/ydhE | *Phytobacter diazotrophicus* | Pd-PT1 | KJOPJP_02778 | BAC0218\|mdtK/ydhE\|sp\|P37340\|MDTK_ECO | 89.278 | 457 | 49 | 0 | 1 | 457 | 1 | 457 | 0 | 814 | 100 | BAC0218\|mdtK/ydhE\|sp\|P37340\|MDTK_ECO |
| 3234_chromosome | mgtA | *Phytobacter diazotrophicus* | Pd-PT1 | KJOPJP_01464 | BAC0087\|mgtA\|sp\|P0ABB8\|ATMA_ECOLI | 85.128 | 901 | 131 | 1 | 1 | 901 | 1 | 898 | 0 | 1600 | 100 | BAC0087\|mgtA\|sp\|P0ABB8\|ATMA_ECOLI |
| 3234_chromosome | mntH/yfeP | *Phytobacter diazotrophicus* | Pd-PT1 | KJOPJP_03871 | BAC0251\|mntH/yfeP\|sp\|P0A769\|MNTH_ECO | 90.291 | 412 | 40 | 0 | 1 | 412 | 1 | 412 | 0 | 731 | 100 | BAC0251\|mntH/yfeP\|sp\|P0A769\|MNTH_ECO |
| 3234_chromosome | mntP/yebN | *Phytobacter diazotrophicus* | Pd-PT1 | KJOPJP_04680 | BAC0252\|mntP/yebN\|sp\|P76264\|MNTP_ECO | 82.796 | 186 | 32 | 0 | 1 | 186 | 1 | 186 | 2.72e-113 | 316 | 99 | BAC0252\|mntP/yebN\|sp\|P76264\|MNTP_ECO |
| 3234_chromosome | mntR | *Phytobacter diazotrophicus* | Pd-PT1 | KJOPJP_02294 | BAC0253\|mntR\|sp\|P0A9F1\|MNTR_ECOLI | 89.542 | 153 | 15 | 1 | 1 | 152 | 1 | 153 | 6,73E-81 | 269 | 97 | BAC0253\|mntR\|sp\|P0A9F1\|MNTR_ECOLI |
| 3234_chromosome | modA | *Phytobacter diazotrophicus* | Pd-PT1 | KJOPJP_02236 | BAC0609\|modA\|sp\|P37329\|MODA_ECOLI | 83.529 | 255 | 42 | 0 | 1 | 255 | 1 | 255 | 6.3e-160 | 439 | 99 | BAC0609\|modA\|sp\|P37329\|MODA_ECOLI |
| 3234_chromosome | modB | *Phytobacter diazotrophicus* | Pd-PT1 | KJOPJP_02237 | BAC0610\|modB\|sp\|P0AF01\|MODB_ECOLI | 91.703 | 229 | 19 | 0 | 1 | 229 | 1 | 229 | 1.23e-140 | 388 | 100 | BAC0610\|modB\|sp\|P0AF01\|MODB_ECOLI |
| 3234_chromosome | modC | *Phytobacter diazotrophicus* | Pd-PT1 | KJOPJP_02238 | BAC0611\|modC\|sp\|P09833\|MODC_ECOLI | 85.795 | 352 | 50 | 0 | 1 | 352 | 1 | 352 | 0 | 583 | 100 | BAC0611\|modC\|sp\|P09833\|MODC_ECOLI |
| 3234_chromosome | modE | *Phytobacter diazotrophicus* | Pd-PT1 | KJOPJP_02233 | BAC0608\|modE\|sp\|P0A9G8\|MODE_ECOLI | 82.061 | 262 | 47 | 0 | 1 | 262 | 1 | 262 | 1.69e-141 | 393 | 100 | BAC0608\|modE\|sp\|P0A9G8\|MODE_ECOLI |
| 3234_chromosome | nfsA | *Phytobacter diazotrophicus* | Pd-PT1 | KJOPJP_00106 | BAC0540\|nfsA\|sp\|P17117\|NFSA_ECOLI | 81.667 | 240 | 44 | 0 | 1 | 240 | 1 | 240 | 3,13E-128 | 398 | 100 | BAC0540\|nfsA\|sp\|P17117\|NFSA_ECOLI |
| 3234_chromosome | nikA | *Phytobacter diazotrophicus* | Pd-PT1 | KJOPJP_01174 | BAC0270\|nikA\|sp\|P33590\|NIKA_ECOLI | 80.88 | 523 | 100 | 0 | 1 | 523 | 2 | 524 | 0 | 899 | 100 | BAC0270\|nikA\|sp\|P33590\|NIKA_ECOLI |
| 3234_chromosome | nikB | *Phytobacter diazotrophicus* | Pd-PT1 | KJOPJP_01173 | BAC0271\|nikB\|sp\|P33591\|NIKB_ECOLI | 84.076 | 314 | 50 | 0 | 1 | 314 | 1 | 314 | 0 | 548 | 100 | BAC0271\|nikB\|sp\|P33591\|NIKB_ECOLI |
| 3234_chromosome | nikC | *Phytobacter diazotrophicus* | Pd-PT1 | KJOPJP_01172 | BAC0272\|nikC\|sp\|P0AFA9\|NIKC_ECOLI | 84.477 | 277 | 43 | 0 | 1 | 277 | 1 | 277 | 5.59e-163 | 449 | 100 | BAC0272\|nikC\|sp\|P0AFA9\|NIKC_ECOLI |
| 3234_chromosome | nikR | *Phytobacter diazotrophicus* | Pd-PT1 | KJOPJP_01169 | BAC0275\|nikR\|sp\|P0A6Z6\|NIKR_ECOLI | 81.818 | 132 | 24 | 0 | 1 | 132 | 1 | 132 | 2.55e-68 | 198 | 89 | BAC0275\|nikR\|sp\|P0A6Z6\|NIKR_ECOLI |
| 3234_chromosome | oqxA | *Phytobacter diazotrophicus* | Pd-PT1 | KJOPJP_03782 | BAC0294\|oqxA\|tr\|Q69HW3\|Q69HW3_ECOL | 90.537 | 391 | 37 | 0 | 1 | 391 | 1 | 391 | 0 | 684 | 100 | BAC0294\|oqxA\|tr\|Q69HW3\|Q69HW3_ECOLX |
| 3234_chromosome | oqxB | *Phytobacter diazotrophicus* | Pd-PT1 | KJOPJP_03781 | BAC0295\|oqxB\|tr\|Q69HW2\|Q69HW2_ECOL | 96.952 | 1050 | 32 | 0 | 1 | 1050 | 1 | 1050 | 0 | 2056 | 100 | BAC0295\|oqxB\|tr\|Q69HW2\|Q69HW2_ECOLX |
| 3234_chromosome | ostA/lptD | *Phytobacter diazotrophicus* | Pd-PT1 | KJOPJP_03177 | BAC0296\|ostA/lptD\|sp\|P31554\|LPTD_ECOLI | 82.398 | 784 | 134 | 3 | 9 | 788 | 1 | 784 | 0 | 1366 | 99 | BAC0296\|ostA/lptD\|sp\|P31554\|LPTD_ECOLI |
| 3234_chromosome | oxyRkp | *Phytobacter diazotrophicus* | Pd-PT1 | KJOPJP_02589 | BAC0536\|oxyRkp\|tr\|C4WZN6\|C4WZN6_KLE | 97.705 | 305 | 7 | 0 | 1 | 305 | 1 | 305 | 0 | 611 | 100 | BAC0536\|oxyRkp\|tr\|C4WZN6\|C4WZN6_KLEP |
| 3234_chromosome | pcoA | *Phytobacter diazotrophicus* | Pd-PT1 | KJOPJP_04602 | BAC0303\|pcoA\|sp\|Q47452\|PCOA_ECOLX | 100 | 605 | 0 | 0 | 1 | 605 | 1 | 605 | 0 | 1255 | 100 | BAC0303\|pcoA\|sp\|Q47452\|PCOA_ECOLX |
| 3234_chromosome | pcoB | *Phytobacter diazotrophicus* | Pd-PT1 | KJOPJP_04601 | BAC0304\|pcoB\|sp\|Q47453\|PCOB_ECOLX | 100 | 296 | 0 | 0 | 3 | 298 | 1 | 296 | 0 | 609 | 99 | BAC0304\|pcoB\|sp\|Q47453\|PCOB_ECOLX |
| 3234_chromosome | pcoC | *Phytobacter diazotrophicus* | Pd-PT1 | KJOPJP_04600 | BAC0305\|pcoC\|sp\|Q47454\|PCOC_ECOLX | 100 | 126 | 0 | 0 | 1 | 126 | 1 | 126 | 1,04E-75 | 256 | 100 | BAC0305\|pcoC\|sp\|Q47454\|PCOC_ECOLX |
| 3234_chromosome | pcoD | *Phytobacter diazotrophicus* | Pd-PT1 | KJOPJP_04599 | BAC0306\|pcoD\|sp\|Q47455\|PCOD_ECOLX | 99.676 | 309 | 1 | 0 | 1 | 309 | 1 | 309 | 0 | 611 | 100 | BAC0306\|pcoD\|sp\|Q47455\|PCOD_ECOLX |
| 3234_chromosome | pcoE | *Phytobacter diazotrophicus* | Pd-PT1 | KJOPJP_04596 | BAC0307\|pcoE\|sp\|Q47459\|PCOE_ECOLX | 90.972 | 144 | 13 | 0 | 1 | 144 | 1 | 144 | 1.94e-83 | 237 | 100 | BAC0307\|pcoE\|sp\|Q47459\|PCOE_ECOLX |
| 3234_chromosome | pcoR | *Phytobacter diazotrophicus* | Pd-PT1 | KJOPJP_04598 | BAC0308\|pcoR\|sp\|Q47456\|PCOR_ECOLX | 99.558 | 226 | 1 | 0 | 1 | 226 | 1 | 226 | 4.31e-167 | 455 | 100 | BAC0308\|pcoR\|sp\|Q47456\|PCOR_ECOLX |
| 3234_chromosome | pcoS | *Phytobacter diazotrophicus* | Pd-PT1 | KJOPJP_04597 | BAC0309\|pcoS\|sp\|Q47457\|PCOS_ECOLX | 98.712 | 466 | 6 | 0 | 1 | 466 | 1 | 466 | 0 | 945 | 100 | BAC0309\|pcoS\|sp\|Q47457\|PCOS_ECOLX |
| 3234_chromosome | phoB | *Phytobacter diazotrophicus* | Pd-PT1 | KJOPJP_00332 | BAC0530\|phoB\|tr\|C4X6T6\|C4X6T6_KLEPN | 90.991 | 222 | 20 | 0 | 1 | 222 | 15 | 236 | 3,26E-136 | 417 | 99 | BAC0530\|phoB\|tr\|C4X6T6\|C4X6T6_KLEPN |
| 3234_chromosome | phoR | *Phytobacter diazotrophicus* | Pd-PT1 | KJOPJP_00333 | BAC0531\|phoR\|tr\|C4X6T5\|C4X6T5_KLEPN | 81.59 | 478 | 87 | 1 | 1 | 477 | 5 | 482 | 0 | 827 | 99 | BAC0531\|phoR\|tr\|C4X6T5\|C4X6T5_KLEPN |
| 3234_chromosome | pitA | *Phytobacter diazotrophicus* | Pd-PT1 | KJOPJP_00004 | BAC0312\|pitA\|sp\|P0AFJ7\|PITA_ECOLI | 85.972 | 499 | 69 | 1 | 1 | 498 | 1 | 499 | 0 | 844 | 100 | BAC0312\|pitA\|sp\|P0AFJ7\|PITA_ECOLI |
| 3234_chromosome | pstA | *Phytobacter diazotrophicus* | Pd-PT1 | KJOPJP_01096 | BAC0315\|pstA\|sp\|P07654\|PSTA_ECOLI | 91.525 | 295 | 25 | 0 | 1 | 295 | 1 | 295 | 0 | 544 | 100 | BAC0315\|pstA\|sp\|P07654\|PSTA_ECOLI |
| 3234_chromosome | pstB | *Phytobacter diazotrophicus* | Pd-PT1 | KJOPJP_01095 | BAC0316\|pstB\|sp\|P0AAH0\|PSTB_ECOLI | 97.276 | 257 | 7 | 0 | 1 | 257 | 1 | 257 | 0 | 526 | 100 | BAC0316\|pstB\|sp\|P0AAH0\|PSTB_ECOLI |
| 3234_chromosome | pstC | *Phytobacter diazotrophicus* | Pd-PT1 | KJOPJP_01097 | BAC0317\|pstC\|sp\|P0AGH8\|PSTC_ECOLI | 94.984 | 319 | 16 | 0 | 1 | 319 | 1 | 319 | 0 | 594 | 100 | BAC0317\|pstC\|sp\|P0AGH8\|PSTC_ECOLI |
| 3234_chromosome | pstS | *Phytobacter diazotrophicus* | Pd-PT1 | KJOPJP_01098 | BAC0318\|pstS\|sp\|P0AG82\|PSTS_ECOLI | 87.861 | 346 | 42 | 0 | 1 | 346 | 1 | 346 | 0 | 602 | 100 | BAC0318\|pstS\|sp\|P0AG82\|PSTS_ECOLI |
| 3234_chromosome | rcnR/yohL | *Phytobacter diazotrophicus* | Pd-PT1 | KJOPJP_03542 | BAC0332\|rcnR/yohL\|sp\|P64530\|RCNR_ECO | 87.778 | 90 | 11 | 0 | 1 | 90 | 1 | 90 | 2,23E-39 | 161 | 100 | BAC0332\|rcnR/yohL\|sp\|P64530\|RCNR_ECOL |
| 3234_chromosome | robA | *Phytobacter diazotrophicus* | Pd-PT1 | KJOPJP_03100 | BAC0334\|robA\|sp\|P0ACI0\|ROB_ECOLI | 81.315 | 289 | 54 | 0 | 1 | 289 | 1 | 289 | 2,26E-164 | 494 | 100 | BAC0334\|robA\|sp\|P0ACI0\|ROB_ECOLI |
| 3234_chromosome | rpoS | *Phytobacter diazotrophicus* | Pd-PT1 | KJOPJP_02997 | BAC0335\|rpoS\|sp\|P35540\|RPOS_SHIFL | 98.788 | 330 | 4 | 0 | 1 | 330 | 1 | 330 | 0 | 652 | 100 | BAC0335\|rpoS\|sp\|P35540\|RPOS_SHIFL |
| 3234_chromosome | silA | *Phytobacter diazotrophicus* | Pd-PT1 | KJOPJP_04609 | BAC0341\|silA\|sp\|Q9ZHC9\|SILA_SALTM | 99.332 | 1048 | 7 | 0 | 1 | 1048 | 1 | 1048 | 0 | 2106 | 100 | BAC0341\|silA\|sp\|Q9ZHC9\|SILA_SALTM |
| 3234_chromosome | silB | *Phytobacter diazotrophicus* | Pd-PT1 | KJOPJP_04610 | BAC0342\|silB\|sp\|Q9ZHD0\|SILB_SALTM | 96.279 | 430 | 16 | 0 | 1 | 430 | 1 | 430 | 0 | 858 | 100 | BAC0342\|silB\|sp\|Q9ZHD0\|SILB_SALTM |
| 3234_chromosome | silC | *Phytobacter diazotrophicus* | Pd-PT1 | KJOPJP_04612 | BAC0343\|silC\|sp\|Q9ZHD2\|SILC_SALTM | 96.746 | 461 | 15 | 0 | 1 | 461 | 1 | 461 | 0 | 908 | 100 | BAC0343\|silC\|sp\|Q9ZHD2\|SILC_SALTM |
| 3234_chromosome | silE | *Phytobacter diazotrophicus* | Pd-PT1 | KJOPJP_04615 | BAC0344\|silE\|sp\|Q9Z4N3\|SILE_SALTM | 80.42 | 143 | 28 | 0 | 1 | 143 | 1 | 143 | 1.19e-84 | 239 | 100 | BAC0344\|silE\|sp\|Q9Z4N3\|SILE_SALTM |
| 3234_chromosome | silF | *Phytobacter diazotrophicus* | Pd-PT1 | KJOPJP_04611 | tr\|R4WBT7\|R4WBT7_KLEPN | 97.436 | 117 | 3 | 0 | 1 | 117 | 1 | 117 | 1.37e-82 | 232 | 100 | tr\|R4WBT7\|R4WBT7_KLEPN |
| 3234_chromosome | silP | *Phytobacter diazotrophicus* | Pd-PT1 | KJOPJP_04607 | BAC0346\|silP\|sp\|Q9ZHC7\|SILP_SALTM | 98.157 | 814 | 14 | 1 | 1 | 813 | 11 | 824 | 0 | 1625 | 100 | BAC0346\|silP\|sp\|Q9ZHC7\|SILP_SALTM |
| 3234_chromosome | silR | *Phytobacter diazotrophicus* | Pd-PT1 | KJOPJP_04613 | BAC0347\|silR\|sp\|Q9ZHD3\|SILR_SALTM | 92.982 | 228 | 14 | 2 | 1 | 226 | 1 | 228 | 1,07E-136 | 419 | 100 | BAC0347\|silR\|sp\|Q9ZHD3\|SILR_SALTM |
| 3234_chromosome | silS | *Phytobacter diazotrophicus* | Pd-PT1 | KJOPJP_04614 | BAC0348\|silS\|sp\|Q9ZHD4\|SILS_SALTM | 92.713 | 494 | 32 | 3 | 1 | 490 | 1 | 494 | 0 | 922 | 99 | BAC0348\|silS\|sp\|Q9ZHD4\|SILS_SALTM |
| 3234_chromosome | smdA | *Phytobacter diazotrophicus* | Pd-PT1 | KJOPJP_03984 | BAC0353\|smdA\|tr\|A7VN01\|A7VN01_SERMA | 81.261 | 587 | 110 | 0 | 1 | 587 | 1 | 587 | 0 | 951 | 100 | BAC0353\|smdA\|tr\|A7VN01\|A7VN01_SERMA |
| 3234_chromosome | sodA | *Phytobacter diazotrophicus* | Pd-PT1 | KJOPJP_02646 | BAC0368\|sodA\|sp\|P00448\|SODM_ECOLI | 97.087 | 206 | 6 | 0 | 1 | 206 | 1 | 206 | 1,32E-136 | 417 | 100 | BAC0368\|sodA\|sp\|P00448\|SODM_ECOLI |
| 3234_chromosome | sodB | *Phytobacter diazotrophicus* | Pd-PT1 | KJOPJP_02789 | BAC0707\|sodB\|sp\|P0AGD3\|SODF_ECOLI | 90.674 | 193 | 18 | 0 | 1 | 193 | 1 | 193 | 2,05E-117 | 367 | 100 | BAC0707\|sodB\|sp\|P0AGD3\|SODF_ECOLI |
| 3234_chromosome | soxR | *Phytobacter diazotrophicus* | Pd-PT1 | KJOPJP_04106 | BAC0370\|soxR\|sp\|P0ACS2\|SOXR_ECOLI | 88.816 | 152 | 17 | 0 | 1 | 152 | 1 | 152 | 7,89E-86 | 281 | 100 | BAC0370\|soxR\|sp\|P0ACS2\|SOXR_ECOLI |
| 3234_chromosome | soxS | *Phytobacter diazotrophicus* | Pd-PT1 | KJOPJP_04105 | BAC0371\|soxS\|sp\|P0A9E2\|SOXS_ECOLI | 90.476 | 105 | 10 | 0 | 1 | 105 | 1 | 105 | 3.8e-69 | 197 | 98 | BAC0371\|soxS\|sp\|P0A9E2\|SOXS_ECOLI |
| 3234_chromosome | sugE | *Phytobacter diazotrophicus* | Pd-PT1 | KJOPJP_02423 | BAC0378\|sugE\|sp\|P69937\|SUGE_ECOLI | 87.5 | 104 | 13 | 0 | 1 | 104 | 1 | 104 | 3.32e-59 | 172 | 99 | BAC0378\|sugE\|sp\|P69937\|SUGE_ECOLI |
| 3234_chromosome | tolC | *Phytobacter diazotrophicus* | Pd-PT1 | KJOPJP_01938 | BAC0393\|tolC\|sp\|P02930\|TOLC_ECOLI | 86.57 | 484 | 61 | 2 | 1 | 480 | 1 | 484 | 0 | 825 | 99 | BAC0393\|tolC\|sp\|P02930\|TOLC_ECOLI |
| 3234_chromosome | ychH | *Phytobacter diazotrophicus* | Pd-PT1 | KJOPJP_03063 | BAC0434\|ychH\|sp\|P0AB49\|YCHH_ECOLI | 88.043 | 92 | 10 | 1 | 1 | 91 | 1 | 92 | 9,57E-32 | 140 | 100 | BAC0434\|ychH\|sp\|P0AB49\|YCHH_ECOLI |
| 3234_chromosome | yieF | *Phytobacter diazotrophicus* | Pd-PT1 | KJOPJP_01088 | BAC0541\|yieF\|sp\|P0AGE6\|YIEF_ECOLI | 86.631 | 187 | 25 | 0 | 1 | 187 | 1 | 187 | 2.32e-122 | 338 | 99 | BAC0541\|yieF\|sp\|P0AGE6\|YIEF_ECOLI |
| 3234_chromosome | zntR/yhdM | *Phytobacter diazotrophicus* | Pd-PT1 | KJOPJP_01283 | BAC0462\|zntR/yhdM\|sp\|P0ACS5\|ZNTR_ECO | 86.861 | 137 | 18 | 0 | 1 | 137 | 1 | 137 | 9.85e-90 | 252 | 99 | BAC0462\|zntR/yhdM\|sp\|P0ACS5\|ZNTR_ECO |
| 3234_chromosome | znuB/yebI | *Phytobacter diazotrophicus* | Pd-PT1 | KJOPJP_04725 | BAC0464\|znuB/yebI\|sp\|P39832\|ZNUB_ECO | 93.103 | 261 | 18 | 0 | 1 | 261 | 1 | 261 | 2,35E-158 | 476 | 100 | BAC0464\|znuB/yebI\|sp\|P39832\|ZNUB_ECOL |
| 3234_chromosome | znuC/yebM | *Phytobacter diazotrophicus* | Pd-PT1 | KJOPJP_04724 | BAC0465\|znuC/yebM\|sp\|P0A9X1\|ZNUC_EC | 88 | 250 | 30 | 0 | 1 | 250 | 1 | 250 | 2,53E-148 | 450 | 99 | BAC0465\|znuC/yebM\|sp\|P0A9X1\|ZNUC_ECO |
| 3234_chromosome | zraR/hydH | *Phytobacter diazotrophicus* | Pd-PT1 | KJOPJP_05131 | BAC0467\|zraR/hydH\|sp\|P14375\|ZRAR_ECO | 83.296 | 443 | 72 | 1 | 1 | 443 | 1 | 441 | 0 | 745 | 100 | BAC0467\|zraR/hydH\|sp\|P14375\|ZRAR_ECOL |
| 3234_chromosome | zupT/ygiE | *Phytobacter diazotrophicus* | Pd-PT1 | KJOPJP_01934 | BAC0469\|zupT/ygiE\|sp\|P0A8H3\|ZUPT_ECO | 88.803 | 259 | 27 | 1 | 1 | 259 | 1 | 257 | 9,00E-142 | 431 | 100 | BAC0469\|zupT/ygiE\|sp\|P0A8H3\|ZUPT_ECOL |
| 3234_chromosome | zur/yjbK | *Phytobacter diazotrophicus* | Pd-PT1 | KJOPJP_04085 | BAC0470\|zur/yjbK\|sp\|P0AC51\|ZUR_ECOLI | 88.304 | 171 | 20 | 0 | 1 | 171 | 1 | 171 | 2.17e-114 | 317 | 100 | BAC0470\|zur/yjbK\|sp\|P0AC51\|ZUR_ECOLI |
| 335_chromosome | acrA | *Phytobacter diazotrophicus* | Pd-PT6 | HAMAGF_02866 | BAC0005\|acrA\|sp\|P0AE06\|ACRA_ECOLI | 84.171 | 398 | 62 | 1 | 1 | 398 | 1 | 397 | 0 | 642 | 100 | BAC0005\|acrA\|sp\|P0AE06\|ACRA_ECOLI |
| 335_chromosome | acrB | *Phytobacter diazotrophicus* | Pd-PT6 | HAMAGF_02867 | BAC0006\|acrB\|sp\|P31224\|ACRB_ECOLI | 89.323 | 1049 | 112 | 0 | 1 | 1049 | 1 | 1049 | 0 | 1909 | 100 | BAC0006\|acrB\|sp\|P31224\|ACRB_ECOLI |
| 335_chromosome | acrD | *Phytobacter diazotrophicus* | Pd-PT6 | HAMAGF_00078 | BAC0563\|acrD\|tr\|Q8ZN77\|Q8ZN77_SALTY | 90.821 | 1035 | 95 | 0 | 1 | 1035 | 1 | 1035 | 0 | 1950 | 99 | BAC0563\|acrD\|tr\|Q8ZN77\|Q8ZN77_SALTY |
| 335_chromosome | actP/yjcG | *Phytobacter diazotrophicus* | Pd-PT6 | HAMAGF_03714 | BAC0564\|actP/yjcG\|sp\|P32705\|ACTP_ECOL | 90.893 | 549 | 50 | 0 | 1 | 549 | 1 | 549 | 0 | 1010 | 100 | BAC0564\|actP/yjcG\|sp\|P32705\|ACTP_ECOLI |
| 335_chromosome | arsB | *Phytobacter diazotrophicus* | Pd-PT6 | HAMAGF_01972 | BAC0577\|arsB\|sp\|P74985\|ARSB_YEREN | 90.676 | 429 | 40 | 0 | 1 | 429 | 1 | 429 | 0 | 767 | 100 | BAC0577\|arsB\|sp\|P74985\|ARSB_YEREN |
| 335_chromosome | arsC | *Phytobacter diazotrophicus* | Pd-PT6 | HAMAGF_01109 | BAC0584\|arsC\|sp\|O50595\|ARSC_ACIMA | 92.199 | 141 | 11 | 0 | 1 | 141 | 1 | 141 | 3,26E-80 | 269 | 100 | BAC0584\|arsC\|sp\|O50595\|ARSC_ACIMA |
| 335_chromosome | arsC | *Phytobacter diazotrophicus* | Pd-PT6 | HAMAGF_01971 | BAC0584\|arsC\|sp\|O50595\|ARSC_ACIMA | 83.688 | 141 | 23 | 0 | 1 | 141 | 1 | 141 | 8.91e-92 | 258 | 100 | BAC0584\|arsC\|sp\|O50595\|ARSC_ACIMA |
| 335_chromosome | arsH | *Phytobacter diazotrophicus* | Pd-PT6 | HAMAGF_01974 | BAC0034\|arsH\|tr\|E8PS81\|E8PS81_YERPE | 91.81 | 232 | 19 | 0 | 1 | 232 | 1 | 232 | 3.49e-163 | 446 | 100 | BAC0034\|arsH\|tr\|E8PS81\|E8PS81_YERPE |
| 335_chromosome | arsR | *Phytobacter diazotrophicus* | Pd-PT6 | HAMAGF_01973 | BAC0588\|arsR\|tr\|P74986\|P74986_YEREN | 81.188 | 101 | 18 | 1 | 1 | 100 | 1 | 101 | 1.53e-58 | 171 | 94 | BAC0588\|arsR\|tr\|P74986\|P74986_YEREN |
| 335_chromosome | baeR | *Phytobacter diazotrophicus* | Pd-PT6 | HAMAGF_00425 | BAC0039\|baeR\|sp\|P69228\|BAER_ECOLI | 93.333 | 240 | 16 | 0 | 1 | 240 | 1 | 240 | 2,21E-152 | 459 | 100 | BAC0039\|baeR\|sp\|P69228\|BAER_ECOLI |
| 335_chromosome | bcr | *Phytobacter diazotrophicus* | Pd-PT6 | HAMAGF_00334 | BAC0041\|bcr\|sp\|P28246\|BCR_ECOLI | 85.859 | 396 | 56 | 0 | 1 | 396 | 1 | 396 | 0 | 661 | 99 | BAC0041\|bcr\|sp\|P28246\|BCR_ECOLI |
| 335_chromosome | bhsA/ycfR/com | *Phytobacter diazotrophicus* | Pd-PT6 | HAMAGF_00763 | BAC0049\|bhsA/ycfR/comC\|sp\|P0AB40\|BHSA | 80 | 85 | 17 | 0 | 1 | 85 | 1 | 85 | 3,83E-31 | 140 | 100 | BAC0049\|bhsA/ycfR/comC\|sp\|P0AB40\|BHSA_ |
| 335_chromosome | copA | *Phytobacter diazotrophicus* | Pd-PT6 | HAMAGF_02845 | BAC0725\|copA\|sp\|Q59385\|COPA_ECOLI | 85.012 | 834 | 124 | 1 | 1 | 833 | 1 | 834 | 0 | 1390 | 100 | BAC0725\|copA\|sp\|Q59385\|COPA_ECOLI |
| 335_chromosome | corA | *Phytobacter diazotrophicus* | Pd-PT6 | HAMAGF_03882 | BAC0641\|corA\|sp\|P0A2R8\|CORA_SALTY | 95.253 | 316 | 15 | 0 | 1 | 316 | 1 | 316 | 0 | 616 | 100 | BAC0641\|corA\|sp\|P0A2R8\|CORA_SALTY |
| 335_chromosome | corC | *Phytobacter diazotrophicus* | Pd-PT6 | HAMAGF_02580 | BAC0088\|corC\|sp\|P0A2L3\|CORC_SALTY | 93.836 | 292 | 17 | 1 | 1 | 291 | 1 | 292 | 0 | 529 | 100 | BAC0088\|corC\|sp\|P0A2L3\|CORC_SALTY |
| 335_chromosome | corD | *Phytobacter diazotrophicus* | Pd-PT6 | HAMAGF_03337 | BAC0644\|corD\|sp\|Q56017\|APAG_SALTY | 85.6 | 125 | 18 | 0 | 1 | 125 | 1 | 125 | 1,25E-61 | 221 | 100 | BAC0644\|corD\|sp\|Q56017\|APAG_SALTY |
| 335_chromosome | cpxA | *Phytobacter diazotrophicus* | Pd-PT6 | HAMAGF_04006 | BAC0532\|cpxA\|tr\|C4WZK5\|C4WZK5_KLEPN | 94.53 | 457 | 25 | 0 | 1 | 457 | 1 | 457 | 0 | 822 | 100 | BAC0532\|cpxA\|tr\|C4WZK5\|C4WZK5_KLEPN |
| 335_chromosome | cpxR | *Phytobacter diazotrophicus* | Pd-PT6 | HAMAGF_04005 | BAC0533\|cpxR\|tr\|C4WZK6\|C4WZK6_KLEPN | 96.121 | 232 | 9 | 0 | 1 | 232 | 1 | 232 | 4.62e-155 | 425 | 100 | BAC0533\|cpxR\|tr\|C4WZK6\|C4WZK6_KLEPN |
| 335_chromosome | cueR/ybbI | *Phytobacter diazotrophicus* | Pd-PT6 | HAMAGF_02844 | BAC0105\|cueR/ybbI\|sp\|P0A9G4\|CUER_ECO | 84.328 | 134 | 21 | 0 | 1 | 134 | 1 | 134 | 2.71e-86 | 243 | 97 | BAC0105\|cueR/ybbI\|sp\|P0A9G4\|CUER_ECO |
| 335_chromosome | cutA | *Phytobacter diazotrophicus* | Pd-PT6 | HAMAGF_03528 | BAC0113\|cutA\|sp\|P69488\|CUTA_ECOLI | 80.392 | 102 | 20 | 0 | 6 | 107 | 11 | 112 | 8.94e-61 | 177 | 95 | BAC0113\|cutA\|sp\|P69488\|CUTA_ECOLI |
| 335_chromosome | cutE/lnt | *Phytobacter diazotrophicus* | Pd-PT6 | HAMAGF_02581 | BAC0115\|cutE/lnt\|sp\|P23930\|LNT_ECOLI | 83.203 | 512 | 86 | 0 | 1 | 512 | 1 | 512 | 0 | 880 | 100 | BAC0115\|cutE/lnt\|sp\|P23930\|LNT_ECOLI |
| 335_chromosome | dsbA | *Phytobacter diazotrophicus* | Pd-PT6 | HAMAGF_04075 | BAC0136\|dsbA\|sp\|P0AEG4\|DSBA_ECOLI | 80.288 | 208 | 40 | 1 | 1 | 207 | 1 | 208 | 1,12E-113 | 359 | 100 | BAC0136\|dsbA\|sp\|P0AEG4\|DSBA_ECOLI |
| 335_chromosome | dsbB | *Phytobacter diazotrophicus* | Pd-PT6 | HAMAGF_01915 | BAC0137\|dsbB\|sp\|P0A6M2\|DSBB_ECOLI | 82.955 | 176 | 30 | 0 | 1 | 176 | 1 | 176 | 1.18e-112 | 313 | 100 | BAC0137\|dsbB\|sp\|P0A6M2\|DSBB_ECOLI |
| 335_chromosome | dsbC | *Phytobacter diazotrophicus* | Pd-PT6 | HAMAGF_05092 | BAC0138\|dsbC\|sp\|P0AEG6\|DSBC_ECOLI | 82.278 | 237 | 41 | 1 | 1 | 237 | 1 | 236 | 5,42E-135 | 412 | 100 | BAC0138\|dsbC\|sp\|P0AEG6\|DSBC_ECOLI |
| 335_chromosome | emmdR | *Phytobacter diazotrophicus* | Pd-PT6 | HAMAGF_00567 | BAC0146\|emmdR\|tr\|D5CJ69\|D5CJ69_ENTC | 89.76 | 459 | 47 | 0 | 1 | 459 | 1 | 459 | 0 | 827 | 99 | BAC0146\|emmdR\|tr\|D5CJ69\|D5CJ69_ENTCC |
| 335_chromosome | emrA | *Phytobacter diazotrophicus* | Pd-PT6 | HAMAGF_05336 | BAC0147\|emrA\|sp\|P27303\|EMRA_ECOLI | 83.077 | 390 | 66 | 0 | 1 | 390 | 1 | 390 | 0 | 659 | 100 | BAC0147\|emrA\|sp\|P27303\|EMRA_ECOLI |
| 335_chromosome | emrB | *Phytobacter diazotrophicus* | Pd-PT6 | HAMAGF_05335 | BAC0148\|emrB\|sp\|P0AEJ0\|EMRB_ECOLI | 94.024 | 502 | 30 | 0 | 1 | 502 | 1 | 502 | 0 | 939 | 98 | BAC0148\|emrB\|sp\|P0AEJ0\|EMRB_ECOLI |
| 335_chromosome | emrD | *Phytobacter diazotrophicus* | Pd-PT6 | HAMAGF_04156 | BAC0149\|emrD\|sp\|P31442\|EMRD_ECOLI | 82.308 | 390 | 69 | 0 | 1 | 390 | 1 | 390 | 0 | 566 | 94 | BAC0149\|emrD\|sp\|P31442\|EMRD_ECOLI |
| 335_chromosome | emrR | *Phytobacter diazotrophicus* | Pd-PT6 | HAMAGF_05337 | BAC0559\|emrR\|sp\|P0ACR9\|MPRA_ECOLI | 91.429 | 175 | 15 | 0 | 1 | 175 | 1 | 175 | 1,52E-105 | 335 | 99 | BAC0559\|emrR\|sp\|P0ACR9\|MPRA_ECOLI |
| 335_chromosome | fabI | *Phytobacter diazotrophicus* | Pd-PT6 | HAMAGF_01510 | BAC0156\|fabI\|sp\|P0AEK4\|FABI_ECOLI | 93.893 | 262 | 16 | 0 | 1 | 262 | 1 | 262 | 0 | 510 | 100 | BAC0156\|fabI\|sp\|P0AEK4\|FABI_ECOLI |
| 335_chromosome | fieF/yiip | *Phytobacter diazotrophicus* | Pd-PT6 | HAMAGF_04000 | BAC0167\|fieF/yiip\|sp\|P69380\|FIEF_ECOLI | 88.356 | 292 | 34 | 0 | 1 | 292 | 1 | 292 | 0 | 516 | 99 | BAC0167\|fieF/yiip\|sp\|P69380\|FIEF_ECOLI |
| 335_chromosome | glpF | *Phytobacter diazotrophicus* | Pd-PT6 | HAMAGF_03987 | BAC0181\|glpF\|sp\|P0AER0\|GLPF_ECOLI | 89.362 | 282 | 29 | 1 | 1 | 282 | 1 | 281 | 0 | 515 | 100 | BAC0181\|glpF\|sp\|P0AER0\|GLPF_ECOLI |

| | | | | | | | | | | | | | | | | | | |
|---|---|---|---|---|---|---|---|---|---|---|---|---|---|---|---|---|---|---|
| 335_chromosome | ibpA | *Phytobacter diazotrophicus* | Pd-PT6 | | HAMAGF_04146 | BAC0194\|ibpA\|sp\|P0C054\|IBPA_ECOLI | 94.161 | 137 | 8 | 0 | 1 | 137 | 1 | 137 | 9,34E-80 | 265 | 100 | BAC0194\|ibpA\|sp\|P0C054\|IBPA_ECOLI |
| 335_chromosome | ibpB | *Phytobacter diazotrophicus* | Pd-PT6 | | HAMAGF_04147 | BAC0195\|ibpB\|sp\|P0C058\|IBPB_ECOLI | 80.986 | 142 | 27 | 0 | 1 | 142 | 1 | 142 | 2,54E-70 | 244 | 100 | BAC0195\|ibpB\|sp\|P0C058\|IBPB_ECOLI |
| 335_chromosome | iclR | *Phytobacter diazotrophicus* | Pd-PT6 | | HAMAGF_03778 | BAC0196\|iclR\|sp\|P16528\|ICLR_ECOLI | 87.591 | 274 | 34 | 0 | 1 | 274 | 1 | 274 | 0 | 497 | 99 | BAC0196\|iclR\|sp\|P16528\|ICLR_ECOLI |
| 335_chromosome | kexD | *Phytobacter diazotrophicus* | Pd-PT6 | | HAMAGF_01022 | BAC0492\|kexD\|tr\|A6TA71\|A6TA71_KLEP7 | 86.017 | 1037 | 145 | 0 | 1 | 1037 | 1 | 1037 | 0 | 1837 | 99 | BAC0492\|kexD\|tr\|A6TA71\|A6TA71_KLEP7 |
| 335_chromosome | kpnE | *Phytobacter diazotrophicus* | Pd-PT6 | | HAMAGF_01128 | BAC0476\|kpnE\|tr\|C4X7Z3\|C4X7Z3_KLEPN | 81.667 | 120 | 22 | 0 | 1 | 120 | 1 | 120 | 1.63e-65 | 189 | 100 | BAC0476\|kpnE\|tr\|C4X7Z3\|C4X7Z3_KLEPN |
| 335_chromosome | kpnF | *Phytobacter diazotrophicus* | Pd-PT6 | | HAMAGF_01129 | BAC0477\|kpnF\|tr\|C4X7Z4\|C4X7Z4_KLEPN | 83.486 | 109 | 18 | 0 | 1 | 109 | 1 | 109 | 6.4e-63 | 182 | 100 | BAC0477\|kpnF\|tr\|C4X7Z4\|C4X7Z4_KLEPN |
| 335_chromosome | kpnO | *Phytobacter diazotrophicus* | Pd-PT6 | | HAMAGF_00316 | BAC0529\|kpnO\|tr\|C4XBC3\|C4XBC3_KLEPN | 82.667 | 375 | 53 | 3 | 1 | 373 | 1 | 365 | 0 | 607 | 100 | BAC0529\|kpnO\|tr\|C4XBC3\|C4XBC3_KLEPN |
| 335_chromosome | marA | *Phytobacter diazotrophicus* | Pd-PT6 | | HAMAGF_01210 | BAC0560\|marA\|sp\|P0ACH5\|MARA_ECOLI | 92.126 | 127 | 10 | 0 | 1 | 127 | 1 | 127 | 2,63E-71 | 245 | 100 | BAC0560\|marA\|sp\|P0ACH5\|MARA_ECOLI |
| 335_chromosome | marR | *Phytobacter diazotrophicus* | Pd-PT6 | | HAMAGF_01211 | BAC0561\|marR\|sp\|P27245\|MARR_ECOLI | 87.5 | 144 | 18 | 0 | 11 | 154 | 1 | 144 | 5,68E-79 | 266 | 94 | BAC0561\|marR\|sp\|P27245\|MARR_ECOLI |
| 335_chromosome | mdfA/cmr | *Phytobacter diazotrophicus* | Pd-PT6 | | HAMAGF_02389 | BAC0208\|mdfA/cmr\|sp\|P0AEY8\|MDFA_ECO | 87.286 | 409 | 52 | 0 | 1 | 409 | 1 | 409 | 0 | 717 | 99 | BAC0208\|mdfA/cmr\|sp\|P0AEY8\|MDFA_ECOL |
| 335_chromosome | mdtB/yegN | *Phytobacter diazotrophicus* | Pd-PT6 | | HAMAGF_00429 | BAC0211\|mdtB/yegN\|sp\|P76398\|MDTB_ECO | 90.288 | 1040 | 101 | 0 | 1 | 1040 | 1 | 1040 | 0 | 1839 | 100 | BAC0211\|mdtB/yegN\|sp\|P76398\|MDTB_ECO |
| 335_chromosome | mdtC/yegO | *Phytobacter diazotrophicus* | Pd-PT6 | | HAMAGF_00428 | BAC0212\|mdtC/yegO\|sp\|P76399\|MDTC_EC | 89.756 | 1025 | 105 | 0 | 1 | 1025 | 1 | 1025 | 0 | 1822 | 100 | BAC0212\|mdtC/yegO\|sp\|P76399\|MDTC_ECO |
| 335_chromosome | mdtG/yceE | *Phytobacter diazotrophicus* | Pd-PT6 | | HAMAGF_00702 | BAC0215\|mdtG/yceE\|sp\|P25744\|MDTG_EC | 83.168 | 404 | 68 | 0 | 2 | 405 | 5 | 408 | 0 | 660 | 99 | BAC0215\|mdtG/yceE\|sp\|P25744\|MDTG_ECO |
| 335_chromosome | mdtK/ydhE | *Phytobacter diazotrophicus* | Pd-PT6 | | HAMAGF_00921 | BAC0218\|mdtK/ydhE\|sp\|P37340\|MDTK_ECO | 89.278 | 457 | 49 | 0 | 1 | 457 | 1 | 457 | 0 | 814 | 100 | BAC0218\|mdtK/ydhE\|sp\|P37340\|MDTK_ECO |
| 335_chromosome | mgtA | *Phytobacter diazotrophicus* | Pd-PT6 | | HAMAGF_03662 | BAC0087\|mgtA\|sp\|P0ABB8\|ATMA_ECOLI | 85.128 | 901 | 131 | 1 | 1 | 901 | 1 | 898 | 0 | 1600 | 100 | BAC0087\|mgtA\|sp\|P0ABB8\|ATMA_ECOLI |
| 335_chromosome | mntH/yfeP | *Phytobacter diazotrophicus* | Pd-PT6 | | HAMAGF_00120 | BAC0251\|mntH/yfeP\|sp\|P0A769\|MNTH_ECO | 90.291 | 412 | 40 | 0 | 1 | 412 | 1 | 412 | 0 | 731 | 100 | BAC0251\|mntH/yfeP\|sp\|P0A769\|MNTH_ECO |
| 335_chromosome | mntP/yebN | *Phytobacter diazotrophicus* | Pd-PT6 | | HAMAGF_01949 | BAC0252\|mntP/yebN\|sp\|P76264\|MNTP_ECO | 82.796 | 186 | 32 | 0 | 1 | 186 | 1 | 186 | 1.87e-113 | 316 | 99 | BAC0252\|mntP/yebN\|sp\|P76264\|MNTP_ECO |
| 335_chromosome | mntR | *Phytobacter diazotrophicus* | Pd-PT6 | | HAMAGF_02437 | BAC0253\|mntR\|sp\|P0A9F1\|MNTR_ECOLI | 89.542 | 153 | 15 | 1 | 1 | 152 | 1 | 153 | 6,73E-81 | 269 | 97 | BAC0253\|mntR\|sp\|P0A9F1\|MNTR_ECOLI |
| 335_chromosome | modA | *Phytobacter diazotrophicus* | Pd-PT6 | | HAMAGF_02496 | BAC0609\|modA\|sp\|P37329\|MODA_ECOLI | 83.922 | 255 | 41 | 0 | 1 | 255 | 1 | 255 | 1,33E-144 | 441 | 99 | BAC0609\|modA\|sp\|P37329\|MODA_ECOLI |
| 335_chromosome | modB | *Phytobacter diazotrophicus* | Pd-PT6 | | HAMAGF_02495 | BAC0610\|modB\|sp\|P0AF01\|MODB_ECOLI | 91.703 | 229 | 19 | 0 | 1 | 229 | 1 | 229 | 1.23e-140 | 388 | 100 | BAC0610\|modB\|sp\|P0AF01\|MODB_ECOLI |
| 335_chromosome | modC | *Phytobacter diazotrophicus* | Pd-PT6 | | HAMAGF_02494 | BAC0611\|modC\|sp\|P09833\|MODC_ECOLI | 85.795 | 352 | 50 | 0 | 1 | 352 | 1 | 352 | 0 | 582 | 100 | BAC0611\|modC\|sp\|P09833\|MODC_ECOLI |
| 335_chromosome | modE | *Phytobacter diazotrophicus* | Pd-PT6 | | HAMAGF_02499 | BAC0608\|modE\|sp\|P0A9G8\|MODE_ECOLI | 81.679 | 262 | 48 | 0 | 1 | 262 | 1 | 262 | 7.09e-141 | 392 | 100 | BAC0608\|modE\|sp\|P0A9G8\|MODE_ECOLI |
| 335_chromosome | nfsA | *Phytobacter diazotrophicus* | Pd-PT6 | | HAMAGF_02374 | BAC0540\|nfsA\|sp\|P17117\|NFSA_ECOLI | 82.083 | 240 | 43 | 0 | 1 | 240 | 1 | 240 | 2.02e-145 | 401 | 100 | BAC0540\|nfsA\|sp\|P17117\|NFSA_ECOLI |
| 335_chromosome | nikA | *Phytobacter diazotrophicus* | Pd-PT6 | | HAMAGF_04463 | BAC0270\|nikA\|sp\|P33590\|NIKA_ECOLI | 81.071 | 523 | 99 | 0 | 1 | 523 | 2 | 524 | 0 | 900 | 100 | BAC0270\|nikA\|sp\|P33590\|NIKA_ECOLI |
| 335_chromosome | nikB | *Phytobacter diazotrophicus* | Pd-PT6 | | HAMAGF_04462 | BAC0271\|nikB\|sp\|P33591\|NIKB_ECOLI | 83.758 | 314 | 51 | 0 | 1 | 314 | 1 | 314 | 0 | 545 | 100 | BAC0271\|nikB\|sp\|P33591\|NIKB_ECOLI |
| 335_chromosome | nikC | *Phytobacter diazotrophicus* | Pd-PT6 | | HAMAGF_04461 | BAC0272\|nikC\|sp\|P0AFA9\|NIKC_ECOLI | 84.477 | 277 | 43 | 0 | 1 | 277 | 1 | 277 | 5.59e-163 | 449 | 100 | BAC0272\|nikC\|sp\|P0AFA9\|NIKC_ECOLI |
| 335_chromosome | nikR | *Phytobacter diazotrophicus* | Pd-PT6 | | HAMAGF_04458 | BAC0275\|nikR\|sp\|P0A6Z6\|NIKR_ECOLI | 81.818 | 132 | 24 | 0 | 1 | 132 | 1 | 132 | 2.09e-68 | 198 | 89 | BAC0275\|nikR\|sp\|P0A6Z6\|NIKR_ECOLI |
| 335_chromosome | oqxA | *Phytobacter diazotrophicus* | Pd-PT6 | | HAMAGF_01771 | BAC0294\|oqxA\|tr\|Q69HW3\|Q69HW3_ECOL | 90.793 | 391 | 36 | 0 | 1 | 391 | 1 | 391 | 0 | 683 | 100 | BAC0294\|oqxA\|tr\|Q69HW3\|Q69HW3_ECOLX |
| 335_chromosome | oqxB | *Phytobacter diazotrophicus* | Pd-PT6 | | HAMAGF_01772 | BAC0295\|oqxB\|tr\|Q69HW2\|Q69HW2_ECOL | 96.952 | 1050 | 32 | 0 | 1 | 1050 | 1 | 1050 | 0 | 2056 | 100 | BAC0295\|oqxB\|tr\|Q69HW2\|Q69HW2_ECOLX |
| 335_chromosome | ostA/lptD | *Phytobacter diazotrophicus* | Pd-PT6 | | HAMAGF_03333 | BAC0296\|ostA/lptD\|sp\|P31554\|LPTD_ECOLI | 81.783 | 785 | 138 | 4 | 9 | 789 | 1 | 784 | 0 | 1358 | 99 | BAC0296\|ostA/lptD\|sp\|P31554\|LPTD_ECOLI |
| 335_chromosome | oxyRkp | *Phytobacter diazotrophicus* | Pd-PT6 | | HAMAGF_03950 | BAC0536\|oxyRkp\|tr\|C4WZN6\|C4WZN6_KLE | 97.705 | 305 | 7 | 0 | 1 | 305 | 1 | 305 | 0 | 611 | 100 | BAC0536\|oxyRkp\|tr\|C4WZN6\|C4WZN6_KLEP |
| 335_chromosome | phoB | *Phytobacter diazotrophicus* | Pd-PT6 | | HAMAGF_00781 | BAC0530\|phoB\|tr\|C4X6T6\|C4X6T6_KLEPN | 90.991 | 222 | 20 | 0 | 1 | 222 | 15 | 236 | 3,26E-136 | 417 | 99 | BAC0530\|phoB\|tr\|C4X6T6\|C4X6T6_KLEPN |
| 335_chromosome | phoR | *Phytobacter diazotrophicus* | Pd-PT6 | | HAMAGF_00780 | BAC0531\|phoR\|tr\|C4X6T5\|C4X6T5_KLEPN | 81.59 | 478 | 87 | 1 | 1 | 477 | 5 | 482 | 0 | 827 | 99 | BAC0531\|phoR\|tr\|C4X6T5\|C4X6T5_KLEPN |
| 335_chromosome | pitA | *Phytobacter diazotrophicus* | Pd-PT6 | | HAMAGF_04416 | BAC0312\|pitA\|sp\|P0AFJ7\|PITA_ECOLI | 86.172 | 499 | 68 | 1 | 1 | 498 | 1 | 499 | 0 | 848 | 100 | BAC0312\|pitA\|sp\|P0AFJ7\|PITA_ECOLI |
| 335_chromosome | pstA | *Phytobacter diazotrophicus* | Pd-PT6 | | HAMAGF_04116 | BAC0315\|pstA\|sp\|P07654\|PSTA_ECOLI | 91.525 | 295 | 25 | 0 | 1 | 295 | 1 | 295 | 0 | 544 | 100 | BAC0315\|pstA\|sp\|P07654\|PSTA_ECOLI |
| 335_chromosome | pstB | *Phytobacter diazotrophicus* | Pd-PT6 | | HAMAGF_04117 | BAC0316\|pstB\|sp\|P0AAH0\|PSTB_ECOLI | 97.276 | 257 | 7 | 0 | 1 | 257 | 1 | 257 | 0 | 526 | 100 | BAC0316\|pstB\|sp\|P0AAH0\|PSTB_ECOLI |
| 335_chromosome | pstC | *Phytobacter diazotrophicus* | Pd-PT6 | | HAMAGF_04115 | BAC0317\|pstC\|sp\|P0AGH8\|PSTC_ECOLI | 94.984 | 319 | 16 | 0 | 1 | 319 | 1 | 319 | 0 | 594 | 100 | BAC0317\|pstC\|sp\|P0AGH8\|PSTC_ECOLI |
| 335_chromosome | pstS | *Phytobacter diazotrophicus* | Pd-PT6 | | HAMAGF_04114 | BAC0318\|pstS\|sp\|P0AG82\|PSTS_ECOLI | 87.861 | 346 | 42 | 0 | 1 | 346 | 1 | 346 | 0 | 602 | 100 | BAC0318\|pstS\|sp\|P0AG82\|PSTS_ECOLI |
| 335_chromosome | robA | *Phytobacter diazotrophicus* | Pd-PT6 | | HAMAGF_03403 | BAC0334\|robA\|sp\|P0ACI0\|ROB_ECOLI | 81.661 | 289 | 53 | 0 | 1 | 289 | 1 | 289 | 0 | 496 | 100 | BAC0334\|robA\|sp\|P0ACI0\|ROB_ECOLI |
| 335_chromosome | rpoS | *Phytobacter diazotrophicus* | Pd-PT6 | | HAMAGF_05248 | BAC0335\|rpoS\|sp\|P35540\|RPOS_SHIFL | 98.485 | 330 | 5 | 0 | 1 | 330 | 1 | 330 | 0 | 650 | 100 | BAC0335\|rpoS\|sp\|P35540\|RPOS_SHIFL |
| 335_chromosome | smdA | *Phytobacter diazotrophicus* | Pd-PT6 | | HAMAGF_02898 | BAC0353\|smdA\|tr\|A7VN01\|A7VN01_SERMA | 81.261 | 587 | 110 | 0 | 1 | 587 | 1 | 587 | 0 | 951 | 100 | BAC0353\|smdA\|tr\|A7VN01\|A7VN01_SERMA |
| 335_chromosome | sodA | *Phytobacter diazotrophicus* | Pd-PT6 | | HAMAGF_04010 | BAC0368\|sodA\|sp\|P00448\|SODM_ECOLI | 96.602 | 206 | 7 | 0 | 1 | 206 | 1 | 206 | 3,78E-136 | 416 | 100 | BAC0368\|sodA\|sp\|P00448\|SODM_ECOLI |
| 335_chromosome | sodB | *Phytobacter diazotrophicus* | Pd-PT6 | | HAMAGF_00933 | BAC0707\|sodB\|sp\|P0AGD3\|SODF_ECOLI | 90.155 | 193 | 19 | 0 | 1 | 193 | 1 | 193 | 2,72E-116 | 364 | 100 | BAC0707\|sodB\|sp\|P0AGD3\|SODF_ECOLI |
| 335_chromosome | sugE | *Phytobacter diazotrophicus* | Pd-PT6 | | HAMAGF_03543 | BAC0378\|sugE\|sp\|P69937\|SUGE_ECOLI | 87.5 | 104 | 13 | 0 | 1 | 104 | 1 | 104 | 3.32e-59 | 172 | 99 | BAC0378\|sugE\|sp\|P69937\|SUGE_ECOLI |
| 335_chromosome | tolC | *Phytobacter diazotrophicus* | Pd-PT6 | | HAMAGF_04899 | BAC0393\|tolC\|sp\|P02930\|TOLC_ECOLI | 86.57 | 484 | 61 | 2 | 1 | 480 | 1 | 484 | 0 | 825 | 99 | BAC0393\|tolC\|sp\|P02930\|TOLC_ECOLI |
| 335_chromosome | ychH | *Phytobacter diazotrophicus* | Pd-PT6 | | HAMAGF_01608 | BAC0434\|ychH\|sp\|P0AB49\|YCHH_ECOLI | 86.957 | 92 | 11 | 1 | 1 | 91 | 1 | 92 | 1,89E-30 | 139 | 100 | BAC0434\|ychH\|sp\|P0AB49\|YCHH_ECOLI |
| 335_chromosome | yieF | *Phytobacter diazotrophicus* | Pd-PT6 | | HAMAGF_04124 | BAC0541\|yieF\|sp\|P0AGE6\|YIEF_ECOLI | 86.631 | 187 | 25 | 0 | 1 | 187 | 1 | 187 | 2.62e-122 | 338 | 99 | BAC0541\|yieF\|sp\|P0AGE6\|YIEF_ECOLI |
| 335_chromosome | zntR/yhdM | *Phytobacter diazotrophicus* | Pd-PT6 | | HAMAGF_04633 | BAC0462\|zntR/yhdM\|sp\|P0ACS5\|ZNTR_ECO | 86.861 | 137 | 18 | 0 | 1 | 137 | 1 | 137 | 9.85e-90 | 252 | 99 | BAC0462\|zntR/yhdM\|sp\|P0ACS5\|ZNTR_ECO |
| 335_chromosome | znuB/yebI | *Phytobacter diazotrophicus* | Pd-PT6 | | HAMAGF_02073 | BAC0464\|znuB/yebI\|sp\|P39832\|ZNUB_ECO | 93.487 | 261 | 17 | 0 | 1 | 261 | 1 | 261 | 2,13E-159 | 479 | 100 | BAC0464\|znuB/yebI\|sp\|P39832\|ZNUB_ECOL |
| 335_chromosome | znuC/yebM | *Phytobacter diazotrophicus* | Pd-PT6 | | HAMAGF_02072 | BAC0465\|znuC/yebM\|sp\|P0A9X1\|ZNUC_EC | 88.4 | 250 | 29 | 0 | 1 | 250 | 1 | 250 | 5,21E-150 | 452 | 99 | BAC0465\|znuC/yebM\|sp\|P0A9X1\|ZNUC_ECO |
| 335_chromosome | zraR/hydH | *Phytobacter diazotrophicus* | Pd-PT6 | | HAMAGF_03795 | BAC0467\|zraR/hydH\|sp\|P14375\|ZRAR_ECO | 83.296 | 443 | 72 | 1 | 1 | 443 | 1 | 441 | 0 | 745 | 100 | BAC0467\|zraR/hydH\|sp\|P14375\|ZRAR_ECOL |
| 335_chromosome | zupT/ygiE | *Phytobacter diazotrophicus* | Pd-PT6 | | HAMAGF_04895 | BAC0469\|zupT/ygiE\|sp\|P0A8H3\|ZUPT_ECO | 88.803 | 259 | 27 | 1 | 1 | 259 | 1 | 257 | 9,00E-142 | 431 | 100 | BAC0469\|zupT/ygiE\|sp\|P0A8H3\|ZUPT_ECOL |
| 335_chromosome | zur/yjbK | *Phytobacter diazotrophicus* | Pd-PT6 | | HAMAGF_03738 | BAC0470\|zur/yjbK\|sp\|P0AC51\|ZUR_ECOLI | 88.304 | 171 | 20 | 0 | 1 | 171 | 1 | 171 | 2.17e-114 | 317 | 100 | BAC0470\|zur/yjbK\|sp\|P0AC51\|ZUR_ECOLI |
| 335_plasmid_AA831 | arsA | *Phytobacter diazotrophicus* | Pd-PT6 | 2 | FJEBCE_0014 | BAC0030\|arsA\|sp\|P52145\|ARSA2_ECOLX | 99.142 | 583 | 5 | 0 | 1 | 583 | 1 | 583 | 0 | 1181 | 100 | BAC0030\|arsA\|sp\|P52145\|ARSA2_ECOLX |
| 335_plasmid_AA831 | arsB | *Phytobacter diazotrophicus* | Pd-PT6 | 2 | FJEBCE_0015 | BAC0576\|arsB\|sp\|P52146\|ARSB2_ECOLX | 99.534 | 429 | 2 | 0 | 1 | 429 | 1 | 429 | 0 | 822 | 100 | BAC0576\|arsB\|sp\|P52146\|ARSB2_ECOLX |
| 335_plasmid_AA831 | arsC | *Phytobacter diazotrophicus* | Pd-PT6 | 2 | FJEBCE_0016 | BAC0583\|arsC\|sp\|P52147\|ARSC2_ECOLX | 99.291 | 141 | 1 | 0 | 1 | 141 | 1 | 141 | 1.43e-102 | 285 | 100 | BAC0583\|arsC\|sp\|P52147\|ARSC2_ECOLX |
| 335_plasmid_AA831 | arsD | *Phytobacter diazotrophicus* | Pd-PT6 | 2 | FJEBCE_0013 | BAC0587\|arsD\|sp\|P52148\|ARSD2_ECOLX | 98.333 | 120 | 2 | 0 | 1 | 120 | 1 | 120 | 1,76E-71 | 245 | 100 | BAC0587\|arsD\|sp\|P52148\|ARSD2_ECOLX |
| 335_plasmid_AA831 | arsR | *Phytobacter diazotrophicus* | Pd-PT6 | 2 | FJEBCE_0012 | BAC0591\|arsR\|sp\|P52144\|ARSR2_ECOLX | 100 | 117 | 0 | 0 | 1 | 117 | 1 | 117 | 2.09e-84 | 237 | 100 | BAC0591\|arsR\|sp\|P52144\|ARSR2_ECOLX |
| 335_plasmid_AA831 | chrA | *Phytobacter diazotrophicus* | Pd-PT6 | 2 | FJEBCE_0056 | tr\|A0ABN6LZT4\|A0ABN6LZT4_9ENTR | 100 | 458 | 0 | 0 | 1 | 458 | 2 | 459 | 0 | 899 | 100 | tr\|A0ABN6LZT4\|A0ABN6LZT4_9ENTR |
| 335_plasmid_AA831 | chrB | *Phytobacter diazotrophicus* | Pd-PT6 | 2 | FJEBCE_0057 | tr\|A0ABN6LZX9\|A0ABN6LZX9_9ENTR | 100 | 325 | 0 | 0 | 1 | 325 | 1 | 325 | 0 | 665 | 100 | tr\|A0ABN6LZX9\|A0ABN6LZX9_9ENTR |
| 335_plasmid_AA831 | ncrA | *Phytobacter diazotrophicus* | Pd-PT6 | 2 | FJEBCE_0061 | BAC0263\|ncrA\|tr\|Q06VT3\|Q06VT3_9BACT | 99.769 | 432 | 1 | 0 | 1 | 432 | 1 | 432 | 0 | 863 | 100 | BAC0263\|ncrA\|tr\|Q06VT3\|Q06VT3_9BACT |
| 335_plasmid_AA831 | ncrB | *Phytobacter diazotrophicus* | Pd-PT6 | 2 | FJEBCE_0062 | BAC0264\|ncrB\|tr\|Q06VT2\|Q06VT2_9BACT | 100 | 89 | 0 | 0 | 1 | 89 | 1 | 89 | 1.15e-61 | 177 | 100 | BAC0264\|ncrB\|tr\|Q06VT2\|Q06VT2_9BACT |
| 335_plasmid_AA831 | ncrC | *Phytobacter diazotrophicus* | Pd-PT6 | 2 | FJEBCE_0063 | BAC0265\|ncrC\|tr\|D5CKG5\|D5CKG5_ENTCC | 100 | 376 | 0 | 0 | 1 | 376 | 1 | 376 | 0 | 768 | 100 | BAC0265\|ncrC\|tr\|D5CKG5\|D5CKG5_ENTCC |
| 335_plasmid_AA831 | ncrY | *Phytobacter diazotrophicus* | Pd-PT6 | 2 | FJEBCE_0064 | BAC0266\|ncrY\|tr\|Q06VT0\|Q06VT0_9BACT | 100 | 136 | 0 | 0 | 1 | 136 | 5 | 140 | 1,67E-85 | 282 | 100 | BAC0266\|ncrY\|tr\|Q06VT0\|Q06VT0_9BACT |
| 335_plasmid_AA831 | pcoA | *Phytobacter diazotrophicus* | Pd-PT6 | 2 | FJEBCE_0118 | BAC0303\|pcoA\|sp\|Q47452\|PCOA_ECOLX | 100 | 605 | 0 | 0 | 1 | 605 | 1 | 605 | 0 | 1255 | 100 | BAC0303\|pcoA\|sp\|Q47452\|PCOA_ECOLX |
| 335_plasmid_AA831 | pcoB | *Phytobacter diazotrophicus* | Pd-PT6 | 2 | FJEBCE_0119 | BAC0304\|pcoB\|sp\|Q47453\|PCOB_ECOLX | 99.662 | 296 | 1 | 0 | 1 | 296 | 1 | 296 | 0 | 607 | 100 | BAC0304\|pcoB\|sp\|Q47453\|PCOB_ECOLX |
| 335_plasmid_AA831 | pcoC | *Phytobacter diazotrophicus* | Pd-PT6 | 2 | FJEBCE_0120 | BAC0305\|pcoC\|sp\|Q47454\|PCOC_ECOLX | 100 | 126 | 0 | 0 | 1 | 126 | 1 | 126 | 1,04E-75 | 256 | 100 | BAC0305\|pcoC\|sp\|Q47454\|PCOC_ECOLX |
| 335_plasmid_AA831 | pcoD | *Phytobacter diazotrophicus* | Pd-PT6 | 2 | FJEBCE_0121 | BAC0306\|pcoD\|sp\|Q47455\|PCOD_ECOLX | 100 | 309 | 0 | 0 | 1 | 309 | 1 | 309 | 0 | 612 | 100 | BAC0306\|pcoD\|sp\|Q47455\|PCOD_ECOLX |
| 335_plasmid_AA831 | pcoE | *Phytobacter diazotrophicus* | Pd-PT6 | 2 | FJEBCE_0124 | BAC0307\|pcoE\|sp\|Q47459\|PCOE_ECOLX | 90.972 | 144 | 13 | 0 | 1 | 144 | 1 | 144 | 1.94e-83 | 237 | 100 | BAC0307\|pcoE\|sp\|Q47459\|PCOE_ECOLX |
| 335_plasmid_AA831 | pcoR | *Phytobacter diazotrophicus* | Pd-PT6 | 2 | FJEBCE_0122 | BAC0308\|pcoR\|sp\|Q47456\|PCOR_ECOLX | 100 | 226 | 0 | 0 | 1 | 226 | 1 | 226 | 6,75E-153 | 457 | 100 | BAC0308\|pcoR\|sp\|Q47456\|PCOR_ECOLX |
| 335_plasmid_AA831 | pcoS | *Phytobacter diazotrophicus* | Pd-PT6 | 2 | FJEBCE_0123 | BAC0309\|pcoS\|sp\|Q47457\|PCOS_ECOLX | 98.712 | 466 | 6 | 0 | 1 | 466 | 1 | 466 | 0 | 945 | 100 | BAC0309\|pcoS\|sp\|Q47457\|PCOS_ECOLX |
| 335_plasmid_AA831 | silA | *Phytobacter diazotrophicus* | Pd-PT6 | 2 | FJEBCE_0111 | BAC0341\|silA\|sp\|Q9ZHC9\|SILA_SALTM | 99.141 | 1048 | 9 | 0 | 1 | 1048 | 1 | 1048 | 0 | 2103 | 100 | BAC0341\|silA\|sp\|Q9ZHC9\|SILA_SALTM |
| 335_plasmid_AA831 | silB | *Phytobacter diazotrophicus* | Pd-PT6 | 2 | FJEBCE_0110 | BAC0342\|silB\|sp\|Q9ZHD0\|SILB_SALTM | 96.047 | 430 | 17 | 0 | 1 | 430 | 1 | 430 | 0 | 857 | 100 | BAC0342\|silB\|sp\|Q9ZHD0\|SILB_SALTM |
| 335_plasmid_AA831 | silC | *Phytobacter diazotrophicus* | Pd-PT6 | 2 | FJEBCE_0108 | BAC0343\|silC\|sp\|Q9ZHD2\|SILC_SALTM | 96.746 | 461 | 15 | 0 | 1 | 461 | 1 | 461 | 0 | 908 | 100 | BAC0343\|silC\|sp\|Q9ZHD2\|SILC_SALTM |
| 335_plasmid_AA831 | silE | *Phytobacter diazotrophicus* | Pd-PT6 | 2 | FJEBCE_0105 | BAC0344\|silE\|sp\|Q9Z4N3\|SILE_SALTM | 80.42 | 143 | 28 | 0 | 1 | 143 | 1 | 143 | 1.19e-84 | 239 | 100 | BAC0344\|silE\|sp\|Q9Z4N3\|SILE_SALTM |
| 335_plasmid_AA831 | silF | *Phytobacter diazotrophicus* | Pd-PT6 | 2 | FJEBCE_0109 | tr\|R4WBT7\|R4WBT7_KLEPN | 97.436 | 117 | 3 | 0 | 1 | 117 | 1 | 117 | 1.37e-82 | 232 | 100 | tr\|R4WBT7\|R4WBT7_KLEPN |
| 335_plasmid_AA831 | silP | *Phytobacter diazotrophicus* | Pd-PT6 | 2 | FJEBCE_0113 | BAC0346\|silP\|sp\|Q9ZHC7\|SILP_SALTM | 97.052 | 814 | 23 | 1 | 1 | 813 | 11 | 824 | 0 | 1610 | 100 | BAC0346\|silP\|sp\|Q9ZHC7\|SILP_SALTM |
| 335_plasmid_AA831 | silR | *Phytobacter diazotrophicus* | Pd-PT6 | 2 | FJEBCE_0107 | BAC0347\|silR\|sp\|Q9ZHD3\|SILR_SALTM | 92.982 | 228 | 14 | 2 | 1 | 226 | 1 | 228 | 1,07E-136 | 419 | 100 | BAC0347\|silR\|sp\|Q9ZHD3\|SILR_SALTM |
| 335_plasmid_AA831 | silS | *Phytobacter diazotrophicus* | Pd-PT6 | 2 | FJEBCE_0106 | BAC0348\|silS\|sp\|Q9ZHD4\|SILS_SALTM | 92.915 | 494 | 31 | 3 | 1 | 490 | 1 | 494 | 0 | 923 | 99 | BAC0348\|silS\|sp\|Q9ZHD4\|SILS_SALTM |
| 386_chromosome | acrA | *Phytobacter diazotrophicus* | | | DAEEAH_03901 | BAC0005\|acrA\|sp\|P0AE06\|ACRA_ECOLI | 84.171 | 398 | 62 | 1 | 1 | 398 | 1 | 397 | 0 | 642 | 100 | BAC0005\|acrA\|sp\|P0AE06\|ACRA_ECOLI |
| 386_chromosome | acrB | *Phytobacter diazotrophicus* | | | DAEEAH_03902 | BAC0006\|acrB\|sp\|P31224\|ACRB_ECOLI | 89.228 | 1049 | 113 | 0 | 1 | 1049 | 1 | 1049 | 0 | 1907 | 100 | BAC0006\|acrB\|sp\|P31224\|ACRB_ECOLI |
| 386_chromosome | acrD | *Phytobacter diazotrophicus* | | | DAEEAH_01363 | BAC0563\|acrD\|tr\|Q8ZN77\|Q8ZN77_SALTY | 90.821 | 1035 | 95 | 0 | 1 | 1035 | 1 | 1035 | 0 | 1950 | 99 | BAC0563\|acrD\|tr\|Q8ZN77\|Q8ZN77_SALTY |
| 386_chromosome | actP/yjcG | *Phytobacter diazotrophicus* | | | DAEEAH_04743 | BAC0564\|actP/yjcG\|sp\|P32705\|ACTP_ECOL | 90.893 | 549 | 50 | 0 | 1 | 549 | 1 | 549 | 0 | 1010 | 100 | BAC0564\|actP/yjcG\|sp\|P32705\|ACTP_ECOLI |
| 386_chromosome | arsC | *Phytobacter diazotrophicus* | | | DAEEAH_02401 | BAC0584\|arsC\|sp\|O50595\|ARSC_ACIMA | 92.199 | 141 | 11 | 0 | 1 | 141 | 1 | 141 | 3,26E-80 | 269 | 100 | BAC0584\|arsC\|sp\|O50595\|ARSC_ACIMA |
| 386_chromosome | baeR | *Phytobacter diazotrophicus* | | | DAEEAH_01697 | BAC0039\|baeR\|sp\|P69228\|BAER_ECOLI | 93.333 | 240 | 16 | 0 | 1 | 240 | 1 | 240 | 2,21E-152 | 459 | 100 | BAC0039\|baeR\|sp\|P69228\|BAER_ECOLI |
| 386_chromosome | bcr | *Phytobacter diazotrophicus* | | | DAEEAH_01588 | BAC0041\|bcr\|sp\|P28246\|BCR_ECOLI | 85.859 | 396 | 56 | 0 | 1 | 396 | 1 | 396 | 0 | 661 | 99 | BAC0041\|bcr\|sp\|P28246\|BCR_ECOLI |
| 386_chromosome | bhsA/ycfR/com | *Phytobacter diazotrophicus* | | | DAEEAH_02044 | BAC0049\|bhsA/ycfR/comC\|sp\|P0AB40\|BHSA | 80 | 85 | 17 | 0 | 1 | 85 | 1 | 85 | 3,83E-31 | 140 | 100 | BAC0049\|bhsA/ycfR/comC\|sp\|P0AB40\|BHSA_ |
| 386_chromosome | copA | *Phytobacter diazotrophicus* | | | DAEEAH_03880 | BAC0725\|copA\|sp\|Q59385\|COPA_ECOLI | 85.012 | 834 | 124 | 1 | 1 | 833 | 1 | 834 | 0 | 1390 | 100 | BAC0725\|copA\|sp\|Q59385\|COPA_ECOLI |
| 386_chromosome | corA | *Phytobacter diazotrophicus* | | | DAEEAH_04945 | BAC0641\|corA\|sp\|P0A2R8\|CORA_SALTY | 95.253 | 316 | 15 | 0 | 1 | 316 | 1 | 316 | 0 | 616 | 100 | BAC0641\|corA\|sp\|P0A2R8\|CORA_SALTY |
| 386_chromosome | corC | *Phytobacter diazotrophicus* | | | DAEEAH_03614 | BAC0088\|corC\|sp\|P0A2L3\|CORC_SALTY | 93.836 | 292 | 17 | 1 | 1 | 291 | 1 | 292 | 0 | 529 | 100 | BAC0088\|corC\|sp\|P0A2L3\|CORC_SALTY |
| 386_chromosome | corD | *Phytobacter diazotrophicus* | | | DAEEAH_04310 | BAC0644\|corD\|sp\|Q56017\|APAG_SALTY | 85.6 | 125 | 18 | 0 | 1 | 125 | 1 | 125 | 1,25E-61 | 221 | 100 | BAC0644\|corD\|sp\|Q56017\|APAG_SALTY |

| | | | | | | | | | | | | | | | | | |
|---|---|---|---|---|---|---|---|---|---|---|---|---|---|---|---|---|---|
| 386_chromosome | cpxA | *Phytobacter diazotrophicus* | | DAEEAH_05069 | BAC0532\|cpxA\|tr\|C4WZK5\|C4WZK5_KLEPN | 94.53 | 457 | 25 | 0 | 1 | 457 | 1 | 457 | 0 | 822 | 100 | BAC0532\|cpxA\|tr\|C4WZK5\|C4WZK5_KLEPN |
| 386_chromosome | cpxR | *Phytobacter diazotrophicus* | | DAEEAH_05068 | BAC0533\|cpxR\|tr\|C4WZK6\|C4WZK6_KLEPN | 96.121 | 232 | 9 | 0 | 1 | 232 | 1 | 232 | 4.62e-155 | 425 | 100 | BAC0533\|cpxR\|tr\|C4WZK6\|C4WZK6_KLEPN |
| 386_chromosome | cueR/ybbI | *Phytobacter diazotrophicus* | | DAEEAH_03879 | BAC0105\|cueR/ybbI\|sp\|P0A9G4\|CUER_ECO | 84.328 | 134 | 21 | 0 | 1 | 134 | 1 | 134 | 2.71e-86 | 243 | 97 | BAC0105\|cueR/ybbI\|sp\|P0A9G4\|CUER_ECOL |
| 386_chromosome | cutA | *Phytobacter diazotrophicus* | | DAEEAH_04705 | BAC0113\|cutA\|sp\|P69488\|CUTA_ECOLI | 80.392 | 102 | 20 | 0 | 6 | 107 | 11 | 112 | 8.94e-61 | 177 | 95 | BAC0113\|cutA\|sp\|P69488\|CUTA_ECOLI |
| 386_chromosome | cutE/lnt | *Phytobacter diazotrophicus* | | DAEEAH_03615 | BAC0115\|cutE/lnt\|sp\|P23930\|LNT_ECOLI | 83.398 | 512 | 85 | 0 | 1 | 512 | 1 | 512 | 0 | 882 | 100 | BAC0115\|cutE/lnt\|sp\|P23930\|LNT_ECOLI |
| 386_chromosome | dsbA | *Phytobacter diazotrophicus* | | DAEEAH_05139 | BAC0136\|dsbA\|sp\|P0AEG4\|DSBA_ECOLI | 80.769 | 208 | 39 | 1 | 1 | 207 | 1 | 208 | 3,51E-114 | 360 | 100 | BAC0136\|dsbA\|sp\|P0AEG4\|DSBA_ECOLI |
| 386_chromosome | dsbB | *Phytobacter diazotrophicus* | | DAEEAH_03050 | BAC0137\|dsbB\|sp\|P0A6M2\|DSBB_ECOLI | 82.955 | 176 | 30 | 0 | 1 | 176 | 1 | 176 | 1.18e-112 | 313 | 100 | BAC0137\|dsbB\|sp\|P0A6M2\|DSBB_ECOLI |
| 386_chromosome | dsbC | *Phytobacter diazotrophicus* | | DAEEAH_00923 | BAC0138\|dsbC\|sp\|P0AEG6\|DSBC_ECOLI | 82.278 | 237 | 41 | 1 | 1 | 237 | 1 | 236 | 5,42E-135 | 412 | 100 | BAC0138\|dsbC\|sp\|P0AEG6\|DSBC_ECOLI |
| 386_chromosome | emmdR | *Phytobacter diazotrophicus* | | DAEEAH_01836 | BAC0146\|emmdR\|tr\|D5CJ69\|D5CJ69_ENTC | 89.542 | 459 | 48 | 0 | 1 | 459 | 1 | 459 | 0 | 825 | 99 | BAC0146\|emmdR\|tr\|D5CJ69\|D5CJ69_ENTCC |
| 386_chromosome | emrA | *Phytobacter diazotrophicus* | | DAEEAH_01167 | BAC0147\|emrA\|sp\|P27303\|EMRA_ECOLI | 83.077 | 390 | 66 | 0 | 1 | 390 | 1 | 390 | 0 | 659 | 100 | BAC0147\|emrA\|sp\|P27303\|EMRA_ECOLI |
| 386_chromosome | emrB | *Phytobacter diazotrophicus* | | DAEEAH_01166 | BAC0148\|emrB\|sp\|P0AEJ0\|EMRB_ECOLI | 94.024 | 502 | 30 | 0 | 1 | 502 | 1 | 502 | 0 | 939 | 98 | BAC0148\|emrB\|sp\|P0AEJ0\|EMRB_ECOLI |
| 386_chromosome | emrD | *Phytobacter diazotrophicus* | | DAEEAH_00025 | BAC0149\|emrD\|sp\|P31442\|EMRD_ECOLI | 82.564 | 390 | 68 | 0 | 1 | 390 | 1 | 390 | 0 | 567 | 94 | BAC0149\|emrD\|sp\|P31442\|EMRD_ECOLI |
| 386_chromosome | emrR | *Phytobacter diazotrophicus* | | DAEEAH_01168 | BAC0559\|emrR\|sp\|P0ACR9\|MPRA_ECOLI | 91.429 | 175 | 15 | 0 | 1 | 175 | 1 | 175 | 1,52E-105 | 335 | 99 | BAC0559\|emrR\|sp\|P0ACR9\|MPRA_ECOLI |
| 386_chromosome | fabI | *Phytobacter diazotrophicus* | | DAEEAH_02774 | BAC0156\|fabI\|sp\|P0AEK4\|FABI_ECOLI | 93.893 | 262 | 16 | 0 | 1 | 262 | 1 | 262 | 0 | 510 | 100 | BAC0156\|fabI\|sp\|P0AEK4\|FABI_ECOLI |
| 386_chromosome | fieF/yiip | *Phytobacter diazotrophicus* | | DAEEAH_05066 | BAC0167\|fieF/yiip\|sp\|P69380\|FIEF_ECOLI | 88.356 | 292 | 34 | 0 | 1 | 292 | 1 | 292 | 0 | 516 | 99 | BAC0167\|fieF/yiip\|sp\|P69380\|FIEF_ECOLI |
| 386_chromosome | glpF | *Phytobacter diazotrophicus* | | DAEEAH_05053 | BAC0181\|glpF\|sp\|P0AER0\|GLPF_ECOLI | 89.362 | 282 | 29 | 1 | 1 | 282 | 1 | 281 | 0 | 515 | 100 | BAC0181\|glpF\|sp\|P0AER0\|GLPF_ECOLI |
| 386_chromosome | ibpA | *Phytobacter diazotrophicus* | | DAEEAH_00017 | BAC0194\|ibpA\|sp\|P0C054\|IBPA_ECOLI | 94.161 | 137 | 8 | 0 | 1 | 137 | 1 | 137 | 9,34E-80 | 265 | 100 | BAC0194\|ibpA\|sp\|P0C054\|IBPA_ECOLI |
| 386_chromosome | ibpB | *Phytobacter diazotrophicus* | | DAEEAH_00018 | BAC0195\|ibpB\|sp\|P0C058\|IBPB_ECOLI | 80.986 | 142 | 27 | 0 | 1 | 142 | 1 | 142 | 2,54E-70 | 244 | 100 | BAC0195\|ibpB\|sp\|P0C058\|IBPB_ECOLI |
| 386_chromosome | iclR | *Phytobacter diazotrophicus* | | DAEEAH_04829 | BAC0196\|iclR\|sp\|P16528\|ICLR_ECOLI | 87.591 | 274 | 34 | 0 | 1 | 274 | 1 | 274 | 0 | 497 | 99 | BAC0196\|iclR\|sp\|P16528\|ICLR_ECOLI |
| 386_chromosome | kexD | *Phytobacter diazotrophicus* | | DAEEAH_02321 | BAC0492\|kexD\|tr\|A6TA71\|A6TA71_KLEP7 | 86.21 | 1037 | 143 | 0 | 1 | 1037 | 1 | 1037 | 0 | 1838 | 99 | BAC0492\|kexD\|tr\|A6TA71\|A6TA71_KLEP7 |
| 386_chromosome | kpnE | *Phytobacter diazotrophicus* | | DAEEAH_02421 | BAC0476\|kpnE\|tr\|C4X7Z3\|C4X7Z3_KLEPN | 81.667 | 120 | 22 | 0 | 1 | 120 | 1 | 120 | 1.63e-65 | 189 | 100 | BAC0476\|kpnE\|tr\|C4X7Z3\|C4X7Z3_KLEPN |
| 386_chromosome | kpnF | *Phytobacter diazotrophicus* | | DAEEAH_02422 | BAC0477\|kpnF\|tr\|C4X7Z4\|C4X7Z4_KLEPN | 83.486 | 109 | 18 | 0 | 1 | 109 | 1 | 109 | 6.4e-63 | 182 | 100 | BAC0477\|kpnF\|tr\|C4X7Z4\|C4X7Z4_KLEPN |
| 386_chromosome | kpnO | *Phytobacter diazotrophicus* | | DAEEAH_01569 | BAC0529\|kpnO\|tr\|C4XBC3\|C4XBC3_KLEPN | 82.667 | 375 | 53 | 3 | 1 | 373 | 1 | 365 | 0 | 607 | 100 | BAC0529\|kpnO\|tr\|C4XBC3\|C4XBC3_KLEPN |
| 386_chromosome | marA | *Phytobacter diazotrophicus* | | DAEEAH_02504 | BAC0560\|marA\|sp\|P0ACH5\|MARA_ECOLI | 92.126 | 127 | 10 | 0 | 1 | 127 | 1 | 127 | 2,63E-71 | 245 | 100 | BAC0560\|marA\|sp\|P0ACH5\|MARA_ECOLI |
| 386_chromosome | marR | *Phytobacter diazotrophicus* | | DAEEAH_02505 | BAC0561\|marR\|sp\|P27245\|MARR_ECOLI | 87.5 | 144 | 18 | 0 | 11 | 154 | 1 | 144 | 5,68E-79 | 266 | 94 | BAC0561\|marR\|sp\|P27245\|MARR_ECOLI |
| 386_chromosome | mdfA/cmr | *Phytobacter diazotrophicus* | | DAEEAH_03406 | BAC0208\|mdfA/cmr\|sp\|P0AEY8\|MDFA_ECO | 86.797 | 409 | 54 | 0 | 1 | 409 | 1 | 409 | 0 | 714 | 99 | BAC0208\|mdfA/cmr\|sp\|P0AEY8\|MDFA_ECOL |
| 386_chromosome | mdtB/yegN | *Phytobacter diazotrophicus* | | DAEEAH_01701 | BAC0211\|mdtB/yegN\|sp\|P76398\|MDTB_ECO | 90 | 1040 | 104 | 0 | 1 | 1040 | 1 | 1040 | 0 | 1835 | 100 | BAC0211\|mdtB/yegN\|sp\|P76398\|MDTB_ECOL |
| 386_chromosome | mdtC/yegO | *Phytobacter diazotrophicus* | | DAEEAH_01700 | BAC0212\|mdtC/yegO\|sp\|P76399\|MDTC_ECO | 89.756 | 1025 | 105 | 0 | 1 | 1025 | 1 | 1025 | 0 | 1823 | 100 | BAC0212\|mdtC/yegO\|sp\|P76399\|MDTC_ECO |
| 386_chromosome | mdtG/yceE | *Phytobacter diazotrophicus* | | DAEEAH_01982 | BAC0215\|mdtG/yceE\|sp\|P25744\|MDTG_ECO | 83.168 | 404 | 68 | 0 | 2 | 405 | 5 | 408 | 0 | 660 | 98 | BAC0215\|mdtG/yceE\|sp\|P25744\|MDTG_ECO |
| 386_chromosome | mdtK/ydhE | *Phytobacter diazotrophicus* | | DAEEAH_02204 | BAC0218\|mdtK/ydhE\|sp\|P37340\|MDTK_ECO | 89.278 | 457 | 49 | 0 | 1 | 457 | 1 | 457 | 0 | 814 | 100 | BAC0218\|mdtK/ydhE\|sp\|P37340\|MDTK_ECOL |
| 386_chromosome | mgtA | *Phytobacter diazotrophicus* | | DAEEAH_04574 | BAC0087\|mgtA\|sp\|P0ABB8\|ATMA_ECOLI | 85.017 | 901 | 132 | 1 | 1 | 901 | 1 | 898 | 0 | 1597 | 100 | BAC0087\|mgtA\|sp\|P0ABB8\|ATMA_ECOLI |
| 386_chromosome | mntH/yfeP | *Phytobacter diazotrophicus* | | DAEEAH_01404 | BAC0251\|mntH/yfeP\|sp\|P0A769\|MNTH_ECO | 90.291 | 412 | 40 | 0 | 1 | 412 | 1 | 412 | 0 | 731 | 100 | BAC0251\|mntH/yfeP\|sp\|P0A769\|MNTH_ECOL |
| 386_chromosome | mntP/yebN | *Phytobacter diazotrophicus* | | DAEEAH_03075 | BAC0252\|mntP/yebN\|sp\|P76264\|MNTP_ECO | 82.796 | 186 | 32 | 0 | 1 | 186 | 1 | 186 | 2.72e-113 | 316 | 99 | BAC0252\|mntP/yebN\|sp\|P76264\|MNTP_ECO |
| 386_chromosome | mntR | *Phytobacter diazotrophicus* | | DAEEAH_03473 | BAC0253\|mntR\|sp\|P0A9F1\|MNTR_ECOLI | 89.542 | 153 | 15 | 1 | 1 | 152 | 1 | 153 | 6,73E-81 | 269 | 97 | BAC0253\|mntR\|sp\|P0A9F1\|MNTR_ECOLI |
| 386_chromosome | modA | *Phytobacter diazotrophicus* | | DAEEAH_03531 | BAC0609\|modA\|sp\|P37329\|MODA_ECOLI | 83.922 | 255 | 41 | 0 | 1 | 255 | 1 | 255 | 1,33E-144 | 441 | 99 | BAC0609\|modA\|sp\|P37329\|MODA_ECOLI |
| 386_chromosome | modB | *Phytobacter diazotrophicus* | | DAEEAH_03530 | BAC0610\|modB\|sp\|P0AF01\|MODB_ECOLI | 91.703 | 229 | 19 | 0 | 1 | 229 | 1 | 229 | 1.23e-140 | 388 | 100 | BAC0610\|modB\|sp\|P0AF01\|MODB_ECOLI |
| 386_chromosome | modC | *Phytobacter diazotrophicus* | | DAEEAH_03529 | BAC0611\|modC\|sp\|P09833\|MODC_ECOLI | 85.795 | 352 | 50 | 0 | 1 | 352 | 1 | 352 | 0 | 582 | 100 | BAC0611\|modC\|sp\|P09833\|MODC_ECOLI |
| 386_chromosome | modE | *Phytobacter diazotrophicus* | | DAEEAH_03534 | BAC0608\|modE\|sp\|P0A9G8\|MODE_ECOLI | 81.679 | 262 | 48 | 0 | 1 | 262 | 1 | 262 | 7.09e-141 | 392 | 100 | BAC0608\|modE\|sp\|P0A9G8\|MODE_ECOLI |
| 386_chromosome | nfsA | *Phytobacter diazotrophicus* | | DAEEAH_03391 | BAC0540\|nfsA\|sp\|P17117\|NFSA_ECOLI | 81.25 | 240 | 45 | 0 | 1 | 240 | 1 | 240 | 1,02E-127 | 397 | 100 | BAC0540\|nfsA\|sp\|P17117\|NFSA_ECOLI |
| 386_chromosome | nikA | *Phytobacter diazotrophicus* | | DAEEAH_00312 | BAC0270\|nikA\|sp\|P33590\|NIKA_ECOLI | 80.688 | 523 | 101 | 0 | 1 | 523 | 2 | 524 | 0 | 897 | 100 | BAC0270\|nikA\|sp\|P33590\|NIKA_ECOLI |
| 386_chromosome | nikB | *Phytobacter diazotrophicus* | | DAEEAH_00311 | BAC0271\|nikB\|sp\|P33591\|NIKB_ECOLI | 84.076 | 314 | 50 | 0 | 1 | 314 | 1 | 314 | 0 | 548 | 100 | BAC0271\|nikB\|sp\|P33591\|NIKB_ECOLI |
| 386_chromosome | nikC | *Phytobacter diazotrophicus* | | DAEEAH_00310 | BAC0272\|nikC\|sp\|P0AFA9\|NIKC_ECOLI | 84.477 | 277 | 43 | 0 | 1 | 277 | 1 | 277 | 5.59e-163 | 449 | 100 | BAC0272\|nikC\|sp\|P0AFA9\|NIKC_ECOLI |
| 386_chromosome | nikR | *Phytobacter diazotrophicus* | | DAEEAH_00307 | BAC0275\|nikR\|sp\|P0A6Z6\|NIKR_ECOLI | 82.576 | 132 | 23 | 0 | 1 | 132 | 1 | 132 | 1.74e-68 | 199 | 89 | BAC0275\|nikR\|sp\|P0A6Z6\|NIKR_ECOLI |
| 386_chromosome | oqxA | *Phytobacter diazotrophicus* | | DAEEAH_02916 | BAC0294\|oqxA\|tr\|Q69HW3\|Q69HW3_ECOL | 90.793 | 391 | 36 | 0 | 1 | 391 | 1 | 391 | 0 | 683 | 100 | BAC0294\|oqxA\|tr\|Q69HW3\|Q69HW3_ECOLX |
| 386_chromosome | oqxB | *Phytobacter diazotrophicus* | | DAEEAH_02917 | BAC0295\|oqxB\|tr\|Q69HW2\|Q69HW2_ECOL | 96.952 | 1050 | 32 | 0 | 1 | 1050 | 1 | 1050 | 0 | 2056 | 100 | BAC0295\|oqxB\|tr\|Q69HW2\|Q69HW2_ECOLX |
| 386_chromosome | ostA/lptD | *Phytobacter diazotrophicus* | | DAEEAH_04306 | BAC0296\|ostA/lptD\|sp\|P31554\|LPTD_ECOLI | 81.656 | 785 | 139 | 4 | 9 | 789 | 1 | 784 | 0 | 1356 | 99 | BAC0296\|ostA/lptD\|sp\|P31554\|LPTD_ECOLI |
| 386_chromosome | oxyRkp | *Phytobacter diazotrophicus* | | DAEEAH_05015 | BAC0536\|oxyRkp\|tr\|C4WZN6\|C4WZN6_KLE | 97.705 | 305 | 7 | 0 | 1 | 305 | 1 | 305 | 0 | 611 | 100 | BAC0536\|oxyRkp\|tr\|C4WZN6\|C4WZN6_KLEP |
| 386_chromosome | phoB | *Phytobacter diazotrophicus* | | DAEEAH_02064 | BAC0530\|phoB\|tr\|C4X6T6\|C4X6T6_KLEPN | 90.991 | 222 | 20 | 0 | 1 | 222 | 15 | 236 | 3,26E-136 | 417 | 99 | BAC0530\|phoB\|tr\|C4X6T6\|C4X6T6_KLEPN |
| 386_chromosome | phoR | *Phytobacter diazotrophicus* | | DAEEAH_02063 | BAC0531\|phoR\|tr\|C4X6T5\|C4X6T5_KLEPN | 81.59 | 478 | 87 | 1 | 1 | 477 | 5 | 482 | 0 | 827 | 99 | BAC0531\|phoR\|tr\|C4X6T5\|C4X6T5_KLEPN |
| 386_chromosome | pitA | *Phytobacter diazotrophicus* | | DAEEAH_00270 | BAC0312\|pitA\|sp\|P0AFJ7\|PITA_ECOLI | 86.172 | 499 | 68 | 1 | 1 | 498 | 1 | 499 | 0 | 848 | 100 | BAC0312\|pitA\|sp\|P0AFJ7\|PITA_ECOLI |
| 386_chromosome | pstA | *Phytobacter diazotrophicus* | | DAEEAH_05180 | BAC0315\|pstA\|sp\|P07654\|PSTA_ECOLI | 91.525 | 295 | 25 | 0 | 1 | 295 | 1 | 295 | 0 | 544 | 100 | BAC0315\|pstA\|sp\|P07654\|PSTA_ECOLI |
| 386_chromosome | pstB | *Phytobacter diazotrophicus* | | DAEEAH_05181 | BAC0316\|pstB\|sp\|P0AAH0\|PSTB_ECOLI | 97.276 | 257 | 7 | 0 | 1 | 257 | 1 | 257 | 0 | 526 | 100 | BAC0316\|pstB\|sp\|P0AAH0\|PSTB_ECOLI |
| 386_chromosome | pstC | *Phytobacter diazotrophicus* | | DAEEAH_05179 | BAC0317\|pstC\|sp\|P0AGH8\|PSTC_ECOLI | 94.984 | 319 | 16 | 0 | 1 | 319 | 1 | 319 | 0 | 594 | 100 | BAC0317\|pstC\|sp\|P0AGH8\|PSTC_ECOLI |
| 386_chromosome | pstS | *Phytobacter diazotrophicus* | | DAEEAH_05178 | BAC0318\|pstS\|sp\|P0AG82\|PSTS_ECOLI | 87.861 | 346 | 42 | 0 | 1 | 346 | 1 | 346 | 0 | 602 | 100 | BAC0318\|pstS\|sp\|P0AG82\|PSTS_ECOLI |
| 386_chromosome | rcnR/yohL | *Phytobacter diazotrophicus* | | DAEEAH_01283 | BAC0332\|rcnR/yohL\|sp\|P64530\|RCNR_ECO | 87.778 | 90 | 11 | 0 | 1 | 90 | 1 | 90 | 2,23E-39 | 161 | 100 | BAC0332\|rcnR/yohL\|sp\|P64530\|RCNR_ECOL |
| 386_chromosome | robA | *Phytobacter diazotrophicus* | | DAEEAH_04382 | BAC0334\|robA\|sp\|P0ACI0\|ROB_ECOLI | 81.661 | 289 | 53 | 0 | 1 | 289 | 1 | 289 | 0 | 496 | 100 | BAC0334\|robA\|sp\|P0ACI0\|ROB_ECOLI |
| 386_chromosome | rpoS | *Phytobacter diazotrophicus* | | DAEEAH_01083 | BAC0335\|rpoS\|sp\|P35540\|RPOS_SHIFL | 98.788 | 330 | 4 | 0 | 1 | 330 | 1 | 330 | 0 | 652 | 100 | BAC0335\|rpoS\|sp\|P35540\|RPOS_SHIFL |
| 386_chromosome | smdA | *Phytobacter diazotrophicus* | | DAEEAH_03934 | BAC0353\|smdA\|tr\|A7VN01\|A7VN01_SERMA | 81.261 | 587 | 110 | 0 | 1 | 587 | 1 | 587 | 0 | 951 | 100 | BAC0353\|smdA\|tr\|A7VN01\|A7VN01_SERMA |
| 386_chromosome | sodA | *Phytobacter diazotrophicus* | | DAEEAH_05073 | BAC0368\|sodA\|sp\|P00448\|SODM_ECOLI | 97.087 | 206 | 6 | 0 | 1 | 206 | 1 | 206 | 1,32E-136 | 417 | 100 | BAC0368\|sodA\|sp\|P00448\|SODM_ECOLI |
| 386_chromosome | sodB | *Phytobacter diazotrophicus* | | DAEEAH_02215 | BAC0707\|sodB\|sp\|P0AGD3\|SODF_ECOLI | 90.674 | 193 | 18 | 0 | 1 | 193 | 1 | 193 | 2,05E-117 | 367 | 100 | BAC0707\|sodB\|sp\|P0AGD3\|SODF_ECOLI |
| 386_chromosome | soxR | *Phytobacter diazotrophicus* | | DAEEAH_04753 | BAC0370\|soxR\|sp\|P0ACS2\|SOXR_ECOLI | 88.816 | 152 | 17 | 0 | 1 | 152 | 1 | 152 | 7,89E-86 | 281 | 100 | BAC0370\|soxR\|sp\|P0ACS2\|SOXR_ECOLI |
| 386_chromosome | soxS | *Phytobacter diazotrophicus* | | DAEEAH_04754 | BAC0371\|soxS\|sp\|P0A9E2\|SOXS_ECOLI | 90.476 | 105 | 10 | 0 | 1 | 105 | 1 | 105 | 3.8e-69 | 197 | 98 | BAC0371\|soxS\|sp\|P0A9E2\|SOXS_ECOLI |
| 386_chromosome | sugE | *Phytobacter diazotrophicus* | | DAEEAH_04689 | BAC0378\|sugE\|sp\|P69937\|SUGE_ECOLI | 87.5 | 104 | 13 | 0 | 1 | 104 | 1 | 104 | 3.32e-59 | 172 | 99 | BAC0378\|sugE\|sp\|P69937\|SUGE_ECOLI |
| 386_chromosome | tolC | *Phytobacter diazotrophicus* | | DAEEAH_00775 | BAC0393\|tolC\|sp\|P02930\|TOLC_ECOLI | 86.57 | 484 | 61 | 2 | 1 | 480 | 1 | 484 | 0 | 825 | 99 | BAC0393\|tolC\|sp\|P02930\|TOLC_ECOLI |
| 386_chromosome | ychH | *Phytobacter diazotrophicus* | | DAEEAH_02872 | BAC0434\|ychH\|sp\|P0AB49\|YCHH_ECOLI | 86.957 | 92 | 11 | 1 | 1 | 91 | 1 | 92 | 1,89E-30 | 139 | 100 | BAC0434\|ychH\|sp\|P0AB49\|YCHH_ECOLI |
| 386_chromosome | yieF | *Phytobacter diazotrophicus* | | DAEEAH_05188 | BAC0541\|yieF\|sp\|P0AGE6\|YIEF_ECOLI | 86.631 | 187 | 25 | 0 | 1 | 187 | 1 | 187 | 2.62e-122 | 338 | 99 | BAC0541\|yieF\|sp\|P0AGE6\|YIEF_ECOLI |
| 386_chromosome | zntR/yhdM | *Phytobacter diazotrophicus* | | DAEEAH_00481 | BAC0462\|zntR/yhdM\|sp\|P0ACS5\|ZNTR_ECO | 86.861 | 137 | 18 | 0 | 1 | 137 | 1 | 137 | 9.85e-90 | 252 | 99 | BAC0462\|zntR/yhdM\|sp\|P0ACS5\|ZNTR_ECO |
| 386_chromosome | znuB/yebI | *Phytobacter diazotrophicus* | | DAEEAH_03119 | BAC0464\|znuB/yebI\|sp\|P39832\|ZNUB_ECOL | 93.87 | 261 | 16 | 0 | 1 | 261 | 1 | 261 | 3,38E-160 | 481 | 100 | BAC0464\|znuB/yebI\|sp\|P39832\|ZNUB_ECOLI |
| 386_chromosome | znuC/yebM | *Phytobacter diazotrophicus* | | DAEEAH_03118 | BAC0465\|znuC/yebM\|sp\|P0A9X1\|ZNUC_EC | 88.4 | 250 | 29 | 0 | 1 | 250 | 1 | 250 | 5,21E-150 | 452 | 99 | BAC0465\|znuC/yebM\|sp\|P0A9X1\|ZNUC_ECO |
| 386_chromosome | zraR/hydH | *Phytobacter diazotrophicus* | | DAEEAH_04844 | BAC0467\|zraR/hydH\|sp\|P14375\|ZRAR_ECO | 83.296 | 443 | 72 | 1 | 1 | 443 | 1 | 441 | 0 | 745 | 100 | BAC0467\|zraR/hydH\|sp\|P14375\|ZRAR_ECOL |
| 386_chromosome | zupT/ygiE | *Phytobacter diazotrophicus* | | DAEEAH_00771 | BAC0469\|zupT/ygiE\|sp\|P0A8H3\|ZUPT_ECO | 88.803 | 259 | 27 | 1 | 1 | 259 | 1 | 257 | 9,00E-142 | 431 | 100 | BAC0469\|zupT/ygiE\|sp\|P0A8H3\|ZUPT_ECOL |
| 386_chromosome | zur/yjbK | *Phytobacter diazotrophicus* | | DAEEAH_04774 | BAC0470\|zur/yjbK\|sp\|P0AC51\|ZUR_ECOLI | 88.304 | 171 | 20 | 0 | 1 | 171 | 1 | 171 | 2.17e-114 | 317 | 100 | BAC0470\|zur/yjbK\|sp\|P0AC51\|ZUR_ECOLI |
| 386_plasmid_AA831 | arsB | *Phytobacter diazotrophicus* | 2 | CKDKKG_0042 | BAC0577\|arsB\|sp\|P74985\|ARSB_YEREN | 90.676 | 429 | 40 | 0 | 27 | 455 | 1 | 429 | 0 | 762 | 94 | BAC0577\|arsB\|sp\|P74985\|ARSB_YEREN |
| 386_plasmid_AA831 | arsC | *Phytobacter diazotrophicus* | 2 | CKDKKG_0043 | BAC0584\|arsC\|sp\|O50595\|ARSC_ACIMA | 85.106 | 141 | 21 | 0 | 1 | 141 | 1 | 141 | 2.38e-93 | 261 | 100 | BAC0584\|arsC\|sp\|O50595\|ARSC_ACIMA |
| 386_plasmid_AA831 | arsH | *Phytobacter diazotrophicus* | 2 | CKDKKG_0040 | BAC0034\|arsH\|tr\|E8PS81\|E8PS81_YERPE | 91.379 | 232 | 20 | 0 | 1 | 232 | 1 | 232 | 6.52e-163 | 445 | 100 | BAC0034\|arsH\|tr\|E8PS81\|E8PS81_YERPE |
| 386_plasmid_AA831 | arsR | *Phytobacter diazotrophicus* | 2 | CKDKKG_0041 | BAC0588\|arsR\|tr\|P74986\|P74986_YEREN | 83.168 | 101 | 16 | 1 | 1 | 100 | 1 | 101 | 2.19e-60 | 176 | 94 | BAC0588\|arsR\|tr\|P74986\|P74986_YEREN |
| 386_plasmid_AA831 | chrA | *Phytobacter diazotrophicus* | 2 | CKDKKG_0121 | tr\|A0ABN6LZT4\|A0ABN6LZT4_9ENTR | 100 | 459 | 0 | 0 | 1 | 459 | 1 | 459 | 0 | 901 | 100 | tr\|A0ABN6LZT4\|A0ABN6LZT4_9ENTR |
| 386_plasmid_AA831 | chrB | *Phytobacter diazotrophicus* | 2 | CKDKKG_0120 | tr\|A0ABN6LZX9\|A0ABN6LZX9_9ENTR | 100 | 325 | 0 | 0 | 1 | 325 | 1 | 325 | 0 | 665 | 100 | tr\|A0ABN6LZX9\|A0ABN6LZX9_9ENTR |
| 386_plasmid_AA831 | merA | *Phytobacter diazotrophicus* | 2 | CKDKKG_0008 | sp\|Q51772\|MERA_PSEFL | 99.635 | 548 | 2 | 0 | 1 | 548 | 1 | 548 | 0 | 1105 | 100 | sp\|Q51772\|MERA_PSEFL |
| 386_plasmid_AA831 | merD | *Phytobacter diazotrophicus* | 2 | CKDKKG_0007 | BAC0666\|merD\|tr\|O66018\|O66018_PSEST | 98.347 | 121 | 2 | 0 | 1 | 121 | 1 | 121 | 8.27e-83 | 233 | 100 | BAC0666\|merD\|tr\|O66018\|O66018_PSEST |
| 386_plasmid_AA831 | merE | *Phytobacter diazotrophicus* | 2 | CKDKKG_0006 | BAC0672\|merE\|tr\|Q79BE4\|Q79BE4_PSEST | 100 | 78 | 0 | 0 | 1 | 78 | 1 | 78 | 3,10E-38 | 157 | 100 | BAC0672\|merE\|tr\|Q79BE4\|Q79BE4_PSEST |
| 386_plasmid_AA831 | merF | *Phytobacter diazotrophicus* | 2 | CKDKKG_0009 | BAC0228\|merF\|tr\|Q2QCN0\|Q2QCN0_9PSED | 100 | 81 | 0 | 0 | 1 | 81 | 1 | 81 | 8,24E-40 | 159 | 100 | BAC0228\|merF\|tr\|Q2QCN0\|Q2QCN0_9PSED |
| 386_plasmid_AA831 | merP | *Phytobacter diazotrophicus* | 2 | CKDKKG_0010 | sp\|Q51770\|MERP_PSEFL | 100 | 91 | 0 | 0 | 1 | 91 | 1 | 91 | 4.01e-62 | 179 | 100 | sp\|Q51770\|MERP_PSEFL |
| 386_plasmid_AA831 | merR2 | *Phytobacter diazotrophicus* | 2 | CKDKKG_0012 | BAC0688\|merR2\|tr\|Q79B70\|Q79B70_PSEST | 94.444 | 144 | 8 | 0 | 1 | 144 | 1 | 144 | 1,18E-85 | 283 | 100 | BAC0688\|merR2\|tr\|Q79B70\|Q79B70_PSEST |
| 386_plasmid_AA831 | merT | *Phytobacter diazotrophicus* | 2 | CKDKKG_0011 | sp\|Q51769\|MERT_PSEFL | 99.138 | 116 | 1 | 0 | 1 | 116 | 1 | 116 | 4,95E-63 | 223 | 100 | sp\|Q51769\|MERT_PSEFL |
| 386_plasmid_AA831 | ncrA | *Phytobacter diazotrophicus* | 2 | CKDKKG_0116 | BAC0263\|ncrA\|tr\|Q06VT3\|Q06VT3_9BACT | 100 | 432 | 0 | 0 | 1 | 432 | 1 | 432 | 0 | 865 | 100 | BAC0263\|ncrA\|tr\|Q06VT3\|Q06VT3_9BACT |
| 386_plasmid_AA831 | ncrB | *Phytobacter diazotrophicus* | 2 | CKDKKG_0115 | BAC0264\|ncrB\|tr\|Q06VT2\|Q06VT2_9BACT | 100 | 89 | 0 | 0 | 1 | 89 | 1 | 89 | 1.15e-61 | 177 | 100 | BAC0264\|ncrB\|tr\|Q06VT2\|Q06VT2_9BACT |
| 386_plasmid_AA831 | ncrC | *Phytobacter diazotrophicus* | 2 | CKDKKG_0114 | BAC0265\|ncrC\|tr\|D5CKG5\|D5CKG5_ENTCC | 100 | 376 | 0 | 0 | 1 | 376 | 1 | 376 | 0 | 768 | 100 | BAC0265\|ncrC\|tr\|D5CKG5\|D5CKG5_ENTCC |
| 386_plasmid_AA831 | ncrY | *Phytobacter diazotrophicus* | 2 | CKDKKG_0113 | BAC0266\|ncrY\|tr\|Q06VT0\|Q06VT0_9BACT | 100 | 136 | 0 | 0 | 1 | 136 | 5 | 140 | 1,67E-85 | 282 | 100 | BAC0266\|ncrY\|tr\|Q06VT0\|Q06VT0_9BACT |
| 386_plasmid_AA831 | pcoA | *Phytobacter diazotrophicus* | 2 | CKDKKG_0058 | BAC0303\|pcoA\|sp\|Q47452\|PCOA_ECOLX | 100 | 605 | 0 | 0 | 1 | 605 | 1 | 605 | 0 | 1255 | 100 | BAC0303\|pcoA\|sp\|Q47452\|PCOA_ECOLX |
| 386_plasmid_AA831 | pcoB | *Phytobacter diazotrophicus* | 2 | CKDKKG_0057 | BAC0304\|pcoB\|sp\|Q47453\|PCOB_ECOLX | 99.662 | 296 | 1 | 0 | 1 | 296 | 1 | 296 | 0 | 607 | 100 | BAC0304\|pcoB\|sp\|Q47453\|PCOB_ECOLX |

| | | | | | | | | | | | | | | | | | |
|---|---|---|---|---|---|---|---|---|---|---|---|---|---|---|---|---|---|
| 386_plasmid_AA831 | pcoC | *Phytobacter diazotrophicus* | 2 | CKDKKG_0056 | BAC0305\|pcoC\|sp\|Q47454\|PCOC_ECOLX | 100 | 126 | 0 | 0 | 1 | 126 | 1 | 126 | 1,04E-75 | 256 | 100 | BAC0305\|pcoC\|sp\|Q47454\|PCOC_ECOLX |
| 386_plasmid_AA831 | pcoD | *Phytobacter diazotrophicus* | 2 | CKDKKG_0055 | BAC0306\|pcoD\|sp\|Q47455\|PCOD_ECOLX | 100 | 309 | 0 | 0 | 1 | 309 | 1 | 309 | 0 | 612 | 100 | BAC0306\|pcoD\|sp\|Q47455\|PCOD_ECOLX |
| 386_plasmid_AA831 | pcoE | *Phytobacter diazotrophicus* | 2 | CKDKKG_0052 | BAC0307\|pcoE\|sp\|Q47459\|PCOE_ECOLX | 90.972 | 144 | 13 | 0 | 1 | 144 | 1 | 144 | 1.94e-83 | 237 | 100 | BAC0307\|pcoE\|sp\|Q47459\|PCOE_ECOLX |
| 386_plasmid_AA831 | pcoR | *Phytobacter diazotrophicus* | 2 | CKDKKG_0054 | BAC0308\|pcoR\|sp\|Q47456\|PCOR_ECOLX | 100 | 226 | 0 | 0 | 1 | 226 | 1 | 226 | 6,75E-153 | 457 | 100 | BAC0308\|pcoR\|sp\|Q47456\|PCOR_ECOLX |
| 386_plasmid_AA831 | pcoS | *Phytobacter diazotrophicus* | 2 | CKDKKG_0053 | BAC0309\|pcoS\|sp\|Q47457\|PCOS_ECOLX | 98.712 | 466 | 6 | 0 | 1 | 466 | 1 | 466 | 0 | 945 | 100 | BAC0309\|pcoS\|sp\|Q47457\|PCOS_ECOLX |
| 386_plasmid_AA831 | silA | *Phytobacter diazotrophicus* | 2 | CKDKKG_0065 | BAC0341\|silA\|sp\|Q9ZHC9\|SILA_SALTM | 99.141 | 1048 | 9 | 0 | 1 | 1048 | 1 | 1048 | 0 | 2103 | 100 | BAC0341\|silA\|sp\|Q9ZHC9\|SILA_SALTM |
| 386_plasmid_AA831 | silB | *Phytobacter diazotrophicus* | 2 | CKDKKG_0066 | BAC0342\|silB\|sp\|Q9ZHD0\|SILB_SALTM | 96.047 | 430 | 17 | 0 | 1 | 430 | 1 | 430 | 0 | 857 | 100 | BAC0342\|silB\|sp\|Q9ZHD0\|SILB_SALTM |
| 386_plasmid_AA831 | silC | *Phytobacter diazotrophicus* | 2 | CKDKKG_0068 | BAC0343\|silC\|sp\|Q9ZHD2\|SILC_SALTM | 96.529 | 461 | 16 | 0 | 1 | 461 | 1 | 461 | 0 | 907 | 100 | BAC0343\|silC\|sp\|Q9ZHD2\|SILC_SALTM |
| 386_plasmid_AA831 | silE | *Phytobacter diazotrophicus* | 2 | CKDKKG_0071 | BAC0344\|silE\|sp\|Q9Z4N3\|SILE_SALTM | 85.315 | 143 | 21 | 0 | 1 | 143 | 1 | 143 | 1,68E-72 | 249 | 100 | BAC0344\|silE\|sp\|Q9Z4N3\|SILE_SALTM |
| 386_plasmid_AA831 | silF | *Phytobacter diazotrophicus* | 2 | CKDKKG_0067 | tr\|R4WBT7\|R4WBT7_KLEPN | 97.436 | 117 | 3 | 0 | 1 | 117 | 1 | 117 | 1.37e-82 | 232 | 100 | tr\|R4WBT7\|R4WBT7_KLEPN |
| 386_plasmid_AA831 | silP | *Phytobacter diazotrophicus* | 2 | CKDKKG_0063 | BAC0346\|silP\|sp\|Q9ZHC7\|SILP_SALTM | 97.052 | 814 | 23 | 1 | 1 | 813 | 11 | 824 | 0 | 1610 | 100 | BAC0346\|silP\|sp\|Q9ZHC7\|SILP_SALTM |
| 386_plasmid_AA831 | silR | *Phytobacter diazotrophicus* | 2 | CKDKKG_0069 | BAC0347\|silR\|sp\|Q9ZHD3\|SILR_SALTM | 92.982 | 228 | 14 | 2 | 1 | 226 | 1 | 228 | 1,07E-136 | 419 | 100 | BAC0347\|silR\|sp\|Q9ZHD3\|SILR_SALTM |
| 386_plasmid_AA831 | silS | *Phytobacter diazotrophicus* | 2 | CKDKKG_0070 | BAC0348\|silS\|sp\|Q9ZHD4\|SILS_SALTM | 92.915 | 494 | 31 | 3 | 1 | 490 | 1 | 494 | 0 | 923 | 99 | BAC0348\|silS\|sp\|Q9ZHD4\|SILS_SALTM |
| 4660_chromosome | acrA | *Phytobacter ursingii* | Pu-PT4b | BHFAHK_01352 | BAC0005\|acrA\|sp\|P0AE06\|ACRA_ECOLI | 84.962 | 399 | 58 | 1 | 1 | 399 | 1 | 397 | 0 | 650 | 100 | BAC0005\|acrA\|sp\|P0AE06\|ACRA_ECOLI |
| 4660_chromosome | acrB | *Phytobacter ursingii* | Pu-PT4b | BHFAHK_01351 | BAC0006\|acrB\|sp\|P31224\|ACRB_ECOLI | 89.418 | 1049 | 111 | 0 | 1 | 1049 | 1 | 1049 | 0 | 1913 | 100 | BAC0006\|acrB\|sp\|P31224\|ACRB_ECOLI |
| 4660_chromosome | acrD | *Phytobacter ursingii* | Pu-PT4b | BHFAHK_04135 | BAC0563\|acrD\|tr\|Q8ZN77\|Q8ZN77_SALTY | 90.531 | 1035 | 98 | 0 | 1 | 1035 | 1 | 1035 | 0 | 1940 | 99 | BAC0563\|acrD\|tr\|Q8ZN77\|Q8ZN77_SALTY |
| 4660_chromosome | actP/yjcG | *Phytobacter ursingii* | Pu-PT4b | BHFAHK_00549 | BAC0564\|actP/yjcG\|sp\|P32705\|ACTP_ECOL | 91.075 | 549 | 49 | 0 | 1 | 549 | 1 | 549 | 0 | 1011 | 100 | BAC0564\|actP/yjcG\|sp\|P32705\|ACTP_ECOLI |
| 4660_chromosome | arsA | *Phytobacter ursingii* | Pu-PT4b | BHFAHK_02509 | BAC0030\|arsA\|sp\|P52145\|ARSA2_ECOLX | 99.142 | 583 | 5 | 0 | 1 | 583 | 1 | 583 | 0 | 1181 | 100 | BAC0030\|arsA\|sp\|P52145\|ARSA2_ECOLX |
| 4660_chromosome | arsA | *Phytobacter ursingii* | Pu-PT4b | BHFAHK_02862 | BAC0030\|arsA\|sp\|P52145\|ARSA2_ECOLX | 99.142 | 583 | 5 | 0 | 1 | 583 | 1 | 583 | 0 | 1181 | 100 | BAC0030\|arsA\|sp\|P52145\|ARSA2_ECOLX |
| 4660_chromosome | arsB | *Phytobacter ursingii* | Pu-PT4b | BHFAHK_02510 | BAC0576\|arsB\|sp\|P52146\|ARSB2_ECOLX | 99.534 | 429 | 2 | 0 | 1 | 429 | 1 | 429 | 0 | 822 | 100 | BAC0576\|arsB\|sp\|P52146\|ARSB2_ECOLX |
| 4660_chromosome | arsB | *Phytobacter ursingii* | Pu-PT4b | BHFAHK_02861 | BAC0576\|arsB\|sp\|P52146\|ARSB2_ECOLX | 99.534 | 429 | 2 | 0 | 1 | 429 | 1 | 429 | 0 | 822 | 100 | BAC0576\|arsB\|sp\|P52146\|ARSB2_ECOLX |
| 4660_chromosome | arsC | *Phytobacter ursingii* | Pu-PT4b | BHFAHK_02511 | BAC0583\|arsC\|sp\|P52147\|ARSC2_ECOLX | 99.291 | 141 | 1 | 0 | 1 | 141 | 1 | 141 | 1.43e-102 | 285 | 100 | BAC0583\|arsC\|sp\|P52147\|ARSC2_ECOLX |
| 4660_chromosome | arsC | *Phytobacter ursingii* | Pu-PT4b | BHFAHK_02860 | BAC0583\|arsC\|sp\|P52147\|ARSC2_ECOLX | 99.291 | 141 | 1 | 0 | 1 | 141 | 1 | 141 | 1.43e-102 | 285 | 100 | BAC0583\|arsC\|sp\|P52147\|ARSC2_ECOLX |
| 4660_chromosome | arsD | *Phytobacter ursingii* | Pu-PT4b | BHFAHK_02508 | BAC0587\|arsD\|sp\|P52148\|ARSD2_ECOLX | 98.333 | 120 | 2 | 0 | 1 | 120 | 1 | 120 | 1,76E-71 | 245 | 100 | BAC0587\|arsD\|sp\|P52148\|ARSD2_ECOLX |
| 4660_chromosome | arsD | *Phytobacter ursingii* | Pu-PT4b | BHFAHK_02863 | BAC0587\|arsD\|sp\|P52148\|ARSD2_ECOLX | 98.333 | 120 | 2 | 0 | 1 | 120 | 1 | 120 | 1,76E-71 | 245 | 100 | BAC0587\|arsD\|sp\|P52148\|ARSD2_ECOLX |
| 4660_chromosome | arsR | *Phytobacter ursingii* | Pu-PT4b | BHFAHK_02507 | BAC0591\|arsR\|sp\|P52144\|ARSR2_ECOLX | 100 | 117 | 0 | 0 | 1 | 117 | 1 | 117 | 2.09e-84 | 237 | 100 | BAC0591\|arsR\|sp\|P52144\|ARSR2_ECOLX |
| 4660_chromosome | arsR | *Phytobacter ursingii* | Pu-PT4b | BHFAHK_02864 | BAC0591\|arsR\|sp\|P52144\|ARSR2_ECOLX | 100 | 117 | 0 | 0 | 1 | 117 | 1 | 117 | 2.09e-84 | 237 | 100 | BAC0591\|arsR\|sp\|P52144\|ARSR2_ECOLX |
| 4660_chromosome | baeR | *Phytobacter ursingii* | Pu-PT4b | BHFAHK_03845 | BAC0039\|baeR\|sp\|P69228\|BAER_ECOLI | 93.333 | 240 | 16 | 0 | 1 | 240 | 1 | 240 | 1,82E-151 | 457 | 100 | BAC0039\|baeR\|sp\|P69228\|BAER_ECOLI |
| 4660_chromosome | bcr | *Phytobacter ursingii* | Pu-PT4b | BHFAHK_03935 | BAC0041\|bcr\|sp\|P28246\|BCR_ECOLI | 86.364 | 396 | 54 | 0 | 1 | 396 | 1 | 396 | 0 | 663 | 99 | BAC0041\|bcr\|sp\|P28246\|BCR_ECOLI |
| 4660_chromosome | bhsA/ycfR/com | *Phytobacter ursingii* | Pu-PT4b | BHFAHK_03424 | BAC0049\|bhsA/ycfR/comC\|sp\|P0AB40\|BHSA | 81.176 | 85 | 16 | 0 | 1 | 85 | 1 | 85 | 8.06e-48 | 142 | 100 | BAC0049\|bhsA/ycfR/comC\|sp\|P0AB40\|BHSA_ |
| 4660_chromosome | copA | *Phytobacter ursingii* | Pu-PT4b | BHFAHK_01374 | BAC0725\|copA\|sp\|Q59385\|COPA_ECOLI | 84.892 | 834 | 125 | 1 | 1 | 833 | 1 | 834 | 0 | 1397 | 100 | BAC0725\|copA\|sp\|Q59385\|COPA_ECOLI |
| 4660_chromosome | corA | *Phytobacter ursingii* | Pu-PT4b | BHFAHK_00072 | BAC0641\|corA\|sp\|P0A2R8\|CORA_SALTY | 95.253 | 316 | 15 | 0 | 1 | 316 | 1 | 316 | 0 | 616 | 100 | BAC0641\|corA\|sp\|P0A2R8\|CORA_SALTY |
| 4660_chromosome | corC | *Phytobacter ursingii* | Pu-PT4b | BHFAHK_01688 | BAC0088\|corC\|sp\|P0A2L3\|CORC_SALTY | 94.178 | 292 | 16 | 1 | 1 | 291 | 1 | 292 | 0 | 529 | 100 | BAC0088\|corC\|sp\|P0A2L3\|CORC_SALTY |
| 4660_chromosome | corD | *Phytobacter ursingii* | Pu-PT4b | BHFAHK_00913 | BAC0644\|corD\|sp\|Q56017\|APAG_SALTY | 85.6 | 125 | 18 | 0 | 1 | 125 | 1 | 125 | 1,25E-61 | 221 | 100 | BAC0644\|corD\|sp\|Q56017\|APAG_SALTY |
| 4660_chromosome | cpxA | *Phytobacter ursingii* | Pu-PT4b | BHFAHK_00185 | BAC0532\|cpxA\|tr\|C4WZK5\|C4WZK5_KLEPN | 94.092 | 457 | 27 | 0 | 1 | 457 | 1 | 457 | 0 | 817 | 100 | BAC0532\|cpxA\|tr\|C4WZK5\|C4WZK5_KLEPN |
| 4660_chromosome | cpxR | *Phytobacter ursingii* | Pu-PT4b | BHFAHK_00186 | BAC0533\|cpxR\|tr\|C4WZK6\|C4WZK6_KLEPN | 96.121 | 232 | 9 | 0 | 1 | 232 | 1 | 232 | 4.62e-155 | 425 | 100 | BAC0533\|cpxR\|tr\|C4WZK6\|C4WZK6_KLEPN |
| 4660_chromosome | cueR/ybbI | *Phytobacter ursingii* | Pu-PT4b | BHFAHK_01375 | BAC0105\|cueR/ybbI\|sp\|P0A9G4\|CUER_ECO | 85.075 | 134 | 20 | 0 | 1 | 134 | 1 | 134 | 9,91E-72 | 244 | 96 | BAC0105\|cueR/ybbI\|sp\|P0A9G4\|CUER_ECOL |
| 4660_chromosome | cutE/lnt | *Phytobacter ursingii* | Pu-PT4b | BHFAHK_01687 | BAC0115\|cutE/lnt\|sp\|P23930\|LNT_ECOLI | 83.953 | 511 | 82 | 0 | 1 | 511 | 1 | 511 | 0 | 886 | 99 | BAC0115\|cutE/lnt\|sp\|P23930\|LNT_ECOLI |
| 4660_chromosome | dsbA | *Phytobacter ursingii* | Pu-PT4b | BHFAHK_00119 | BAC0136\|dsbA\|sp\|P0AEG4\|DSBA_ECOLI | 81.25 | 208 | 38 | 1 | 1 | 207 | 1 | 208 | 5.45e-131 | 362 | 100 | BAC0136\|dsbA\|sp\|P0AEG4\|DSBA_ECOLI |
| 4660_chromosome | dsbB | *Phytobacter ursingii* | Pu-PT4b | BHFAHK_02326 | BAC0137\|dsbB\|sp\|P0A6M2\|DSBB_ECOLI | 81.818 | 176 | 32 | 0 | 1 | 176 | 1 | 176 | 2.84e-111 | 310 | 100 | BAC0137\|dsbB\|sp\|P0A6M2\|DSBB_ECOLI |
| 4660_chromosome | dsbC | *Phytobacter ursingii* | Pu-PT4b | BHFAHK_04586 | BAC0138\|dsbC\|sp\|P0AEG6\|DSBC_ECOLI | 81.435 | 237 | 43 | 1 | 1 | 237 | 1 | 236 | 4,50E-134 | 413 | 100 | BAC0138\|dsbC\|sp\|P0AEG6\|DSBC_ECOLI |
| 4660_chromosome | emmdR | *Phytobacter ursingii* | Pu-PT4b | BHFAHK_03619 | BAC0146\|emmdR\|tr\|D5CJ69\|D5CJ69_ENTC | 89.542 | 459 | 48 | 0 | 1 | 459 | 1 | 459 | 0 | 825 | 99 | BAC0146\|emmdR\|tr\|D5CJ69\|D5CJ69_ENTCC |
| 4660_chromosome | emrA | *Phytobacter ursingii* | Pu-PT4b | BHFAHK_04361 | BAC0147\|emrA\|sp\|P27303\|EMRA_ECOLI | 83.077 | 390 | 66 | 0 | 1 | 390 | 1 | 390 | 0 | 660 | 100 | BAC0147\|emrA\|sp\|P27303\|EMRA_ECOLI |
| 4660_chromosome | emrB | *Phytobacter ursingii* | Pu-PT4b | BHFAHK_04362 | BAC0148\|emrB\|sp\|P0AEJ0\|EMRB_ECOLI | 93.426 | 502 | 33 | 0 | 1 | 502 | 1 | 502 | 0 | 937 | 98 | BAC0148\|emrB\|sp\|P0AEJ0\|EMRB_ECOLI |
| 4660_chromosome | emrD | *Phytobacter ursingii* | Pu-PT4b | BHFAHK_05194 | BAC0149\|emrD\|sp\|P31442\|EMRD_ECOLI | 82.234 | 394 | 69 | 1 | 1 | 394 | 1 | 393 | 0 | 569 | 95 | BAC0149\|emrD\|sp\|P31442\|EMRD_ECOLI |
| 4660_chromosome | emrR | *Phytobacter ursingii* | Pu-PT4b | BHFAHK_04360 | BAC0559\|emrR\|sp\|P0ACR9\|MPRA_ECOLI | 90.857 | 175 | 16 | 0 | 1 | 175 | 1 | 175 | 4.55e-121 | 334 | 99 | BAC0559\|emrR\|sp\|P0ACR9\|MPRA_ECOLI |
| 4660_chromosome | fabI | *Phytobacter ursingii* | Pu-PT4b | BHFAHK_02591 | BAC0156\|fabI\|sp\|P0AEK4\|FABI_ECOLI | 93.893 | 262 | 16 | 0 | 1 | 262 | 1 | 262 | 0 | 510 | 100 | BAC0156\|fabI\|sp\|P0AEK4\|FABI_ECOLI |
| 4660_chromosome | fieF/yiip | *Phytobacter ursingii* | Pu-PT4b | BHFAHK_00188 | BAC0167\|fieF/yiip\|sp\|P69380\|FIEF_ECOLI | 87.671 | 292 | 36 | 0 | 1 | 292 | 1 | 292 | 0 | 516 | 99 | BAC0167\|fieF/yiip\|sp\|P69380\|FIEF_ECOLI |
| 4660_chromosome | glpF | *Phytobacter ursingii* | Pu-PT4b | BHFAHK_00201 | BAC0181\|glpF\|sp\|P0AER0\|GLPF_ECOLI | 89.362 | 282 | 29 | 1 | 1 | 282 | 1 | 281 | 0 | 515 | 100 | BAC0181\|glpF\|sp\|P0AER0\|GLPF_ECOLI |
| 4660_chromosome | ibpA | *Phytobacter ursingii* | Pu-PT4b | BHFAHK_05182 | BAC0194\|ibpA\|sp\|P0C054\|IBPA_ECOLI | 94.161 | 137 | 8 | 0 | 1 | 137 | 1 | 137 | 1.9e-95 | 266 | 100 | BAC0194\|ibpA\|sp\|P0C054\|IBPA_ECOLI |
| 4660_chromosome | ibpB | *Phytobacter ursingii* | Pu-PT4b | BHFAHK_05183 | BAC0195\|ibpB\|sp\|P0C058\|IBPB_ECOLI | 80.986 | 142 | 27 | 0 | 1 | 142 | 1 | 142 | 5,01E-70 | 243 | 100 | BAC0195\|ibpB\|sp\|P0C058\|IBPB_ECOLI |
| 4660_chromosome | iclR | *Phytobacter ursingii* | Pu-PT4b | BHFAHK_00471 | BAC0196\|iclR\|sp\|P16528\|ICLR_ECOLI | 87.226 | 274 | 35 | 0 | 1 | 274 | 1 | 274 | 0 | 495 | 99 | BAC0196\|iclR\|sp\|P16528\|ICLR_ECOLI |
| 4660_chromosome | kexD | *Phytobacter ursingii* | Pu-PT4b | BHFAHK_03096 | BAC0492\|kexD\|tr\|A6TA71\|A6TA71_KLEP7 | 86.403 | 1037 | 141 | 0 | 1 | 1037 | 1 | 1037 | 0 | 1841 | 99 | BAC0492\|kexD\|tr\|A6TA71\|A6TA71_KLEP7 |
| 4660_chromosome | kpnE | *Phytobacter ursingii* | Pu-PT4b | BHFAHK_02973 | BAC0476\|kpnE\|tr\|C4X7Z3\|C4X7Z3_KLEPN | 80 | 120 | 24 | 0 | 1 | 120 | 1 | 120 | 4.06e-64 | 186 | 100 | BAC0476\|kpnE\|tr\|C4X7Z3\|C4X7Z3_KLEPN |
| 4660_chromosome | kpnF | *Phytobacter ursingii* | Pu-PT4b | BHFAHK_02972 | BAC0477\|kpnF\|tr\|C4X7Z4\|C4X7Z4_KLEPN | 82.569 | 109 | 19 | 0 | 1 | 109 | 1 | 109 | 3.55e-61 | 177 | 100 | BAC0477\|kpnF\|tr\|C4X7Z4\|C4X7Z4_KLEPN |
| 4660_chromosome | kpnO | *Phytobacter ursingii* | Pu-PT4b | BHFAHK_03952 | BAC0529\|kpnO\|tr\|C4XBC3\|C4XBC3_KLEPN | 81.067 | 375 | 59 | 3 | 1 | 373 | 1 | 365 | 0 | 602 | 100 | BAC0529\|kpnO\|tr\|C4XBC3\|C4XBC3_KLEPN |
| 4660_chromosome | marA | *Phytobacter ursingii* | Pu-PT4b | BHFAHK_02891 | BAC0560\|marA\|sp\|P0ACH5\|MARA_ECOLI | 92.126 | 127 | 10 | 0 | 1 | 127 | 1 | 127 | 2,63E-71 | 245 | 100 | BAC0560\|marA\|sp\|P0ACH5\|MARA_ECOLI |
| 4660_chromosome | marR | *Phytobacter ursingii* | Pu-PT4b | BHFAHK_02890 | BAC0561\|marR\|sp\|P27245\|MARR_ECOLI | 87.5 | 144 | 18 | 0 | 11 | 154 | 1 | 144 | 5,68E-79 | 266 | 94 | BAC0561\|marR\|sp\|P27245\|MARR_ECOLI |
| 4660_chromosome | mdfA/cmr | *Phytobacter ursingii* | Pu-PT4b | BHFAHK_01883 | BAC0208\|mdfA/cmr\|sp\|P0AEY8\|MDFA_ECO | 86.308 | 409 | 56 | 0 | 1 | 409 | 1 | 409 | 0 | 713 | 99 | BAC0208\|mdfA/cmr\|sp\|P0AEY8\|MDFA_ECOL |
| 4660_chromosome | mdtB/yegN | *Phytobacter ursingii* | Pu-PT4b | BHFAHK_03841 | BAC0211\|mdtB/yegN\|sp\|P76398\|MDTB_ECO | 89.904 | 1040 | 105 | 0 | 1 | 1040 | 1 | 1040 | 0 | 1832 | 100 | BAC0211\|mdtB/yegN\|sp\|P76398\|MDTB_ECOL |
| 4660_chromosome | mdtC/yegO | *Phytobacter ursingii* | Pu-PT4b | BHFAHK_03842 | BAC0212\|mdtC/yegO\|sp\|P76399\|MDTC_EC | 89.951 | 1025 | 103 | 0 | 1 | 1025 | 1 | 1025 | 0 | 1828 | 100 | BAC0212\|mdtC/yegO\|sp\|P76399\|MDTC_ECO |
| 4660_chromosome | mdtG/yceE | *Phytobacter ursingii* | Pu-PT4b | BHFAHK_03486 | BAC0215\|mdtG/yceE\|sp\|P25744\|MDTG_EC | 84.328 | 402 | 60 | 1 | 2 | 403 | 5 | 403 | 0 | 660 | 98 | BAC0215\|mdtG/yceE\|sp\|P25744\|MDTG_ECO |
| 4660_chromosome | mdtK/ydhE | *Phytobacter ursingii* | Pu-PT4b | BHFAHK_03194 | BAC0218\|mdtK/ydhE\|sp\|P37340\|MDTK_ECO | 88.84 | 457 | 51 | 0 | 1 | 457 | 1 | 457 | 0 | 810 | 100 | BAC0218\|mdtK/ydhE\|sp\|P37340\|MDTK_ECOL |
| 4660_chromosome | mgtA | *Phytobacter ursingii* | Pu-PT4b | BHFAHK_00712 | BAC0087\|mgtA\|sp\|P0ABB8\|ATMA_ECOLI | 85.683 | 901 | 126 | 1 | 1 | 901 | 1 | 898 | 0 | 1607 | 100 | BAC0087\|mgtA\|sp\|P0ABB8\|ATMA_ECOLI |
| 4660_chromosome | mntH/yfeP | *Phytobacter ursingii* | Pu-PT4b | BHFAHK_04093 | BAC0251\|mntH/yfeP\|sp\|P0A769\|MNTH_ECO | 89.563 | 412 | 43 | 0 | 1 | 412 | 1 | 412 | 0 | 728 | 100 | BAC0251\|mntH/yfeP\|sp\|P0A769\|MNTH_ECOL |
| 4660_chromosome | mntP/yebN | *Phytobacter ursingii* | Pu-PT4b | BHFAHK_02221 | BAC0252\|mntP/yebN\|sp\|P76264\|MNTP_ECO | 84.409 | 186 | 29 | 0 | 1 | 186 | 1 | 186 | 3,61E-100 | 323 | 99 | BAC0252\|mntP/yebN\|sp\|P76264\|MNTP_ECO |
| 4660_chromosome | mntR | *Phytobacter ursingii* | Pu-PT4b | BHFAHK_01837 | BAC0253\|mntR\|sp\|P0A9F1\|MNTR_ECOLI | 88.235 | 153 | 17 | 1 | 1 | 152 | 1 | 153 | 2.04e-93 | 263 | 97 | BAC0253\|mntR\|sp\|P0A9F1\|MNTR_ECOLI |
| 4660_chromosome | modA | *Phytobacter ursingii* | Pu-PT4b | BHFAHK_01775 | BAC0609\|modA\|sp\|P37329\|MODA_ECOLI | 84.314 | 255 | 40 | 0 | 1 | 255 | 1 | 255 | 2,11E-145 | 443 | 99 | BAC0609\|modA\|sp\|P37329\|MODA_ECOLI |
| 4660_chromosome | modB | *Phytobacter ursingii* | Pu-PT4b | BHFAHK_01776 | BAC0610\|modB\|sp\|P0AF01\|MODB_ECOLI | 92.576 | 229 | 17 | 0 | 1 | 229 | 1 | 229 | 1,09E-125 | 391 | 100 | BAC0610\|modB\|sp\|P0AF01\|MODB_ECOLI |
| 4660_chromosome | modC | *Phytobacter ursingii* | Pu-PT4b | BHFAHK_01777 | BAC0611\|modC\|sp\|P09833\|MODC_ECOLI | 86.648 | 352 | 47 | 0 | 1 | 352 | 1 | 352 | 0 | 590 | 100 | BAC0611\|modC\|sp\|P09833\|MODC_ECOLI |
| 4660_chromosome | ncrA | *Phytobacter ursingii* | Pu-PT4b | BHFAHK_04788 | BAC0698\|ncrA\|tr\|Q1KLR2\|Q1KLR2_SERMA | 82.407 | 432 | 76 | 0 | 1 | 432 | 1 | 432 | 0 | 718 | 100 | BAC0698\|ncrA\|tr\|Q1KLR2\|Q1KLR2_SERMA |
| 4660_chromosome | ncrC | *Phytobacter ursingii* | Pu-PT4b | BHFAHK_04786 | BAC0265\|ncrC\|tr\|D5CKG5\|D5CKG5_ENTCC | 86.649 | 382 | 43 | 2 | 1 | 382 | 1 | 374 | 0 | 683 | 99 | BAC0265\|ncrC\|tr\|D5CKG5\|D5CKG5_ENTCC |
| 4660_chromosome | nfsA | *Phytobacter ursingii* | Pu-PT4b | BHFAHK_01896 | BAC0540\|nfsA\|sp\|P17117\|NFSA_ECOLI | 82.083 | 240 | 43 | 0 | 1 | 240 | 1 | 240 | 1,55E-129 | 402 | 100 | BAC0540\|nfsA\|sp\|P17117\|NFSA_ECOLI |
| 4660_chromosome | nikA | *Phytobacter ursingii* | Pu-PT4b | BHFAHK_00279 | BAC0270\|nikA\|sp\|P33590\|NIKA_ECOLI | 81.071 | 523 | 99 | 0 | 1 | 523 | 2 | 524 | 0 | 896 | 100 | BAC0270\|nikA\|sp\|P33590\|NIKA_ECOLI |
| 4660_chromosome | nikB | *Phytobacter ursingii* | Pu-PT4b | BHFAHK_00278 | BAC0271\|nikB\|sp\|P33591\|NIKB_ECOLI | 83.758 | 314 | 51 | 0 | 1 | 314 | 1 | 314 | 0 | 548 | 100 | BAC0271\|nikB\|sp\|P33591\|NIKB_ECOLI |
| 4660_chromosome | nikC | *Phytobacter ursingii* | Pu-PT4b | BHFAHK_00277 | BAC0272\|nikC\|sp\|P0AFA9\|NIKC_ECOLI | 84.477 | 277 | 43 | 0 | 1 | 277 | 1 | 277 | 2,11E-146 | 447 | 100 | BAC0272\|nikC\|sp\|P0AFA9\|NIKC_ECOLI |
| 4660_chromosome | nikR | *Phytobacter ursingii* | Pu-PT4b | BHFAHK_00274 | BAC0275\|nikR\|sp\|P0A6Z6\|NIKR_ECOLI | 85.606 | 132 | 19 | 0 | 1 | 132 | 1 | 132 | 6.87e-72 | 207 | 89 | BAC0275\|nikR\|sp\|P0A6Z6\|NIKR_ECOLI |
| 4660_chromosome | nirB | *Phytobacter ursingii* | Pu-PT4b | BHFAHK_04787 | BAC0277\|nirB\|tr\|Q6RUG2\|Q6RUG2_KLEOX | 85.393 | 89 | 13 | 0 | 1 | 89 | 1 | 89 | 6,43E-39 | 158 | 100 | BAC0277\|nirB\|tr\|Q6RUG2\|Q6RUG2_KLEOX |
| 4660_chromosome | ostA/lptD | *Phytobacter ursingii* | Pu-PT4b | BHFAHK_00917 | BAC0296\|ostA/lptD\|sp\|P31554\|LPTD_ECOLI | 82.015 | 784 | 137 | 3 | 9 | 788 | 1 | 784 | 0 | 1363 | 99 | BAC0296\|ostA/lptD\|sp\|P31554\|LPTD_ECOLI |
| 4660_chromosome | oxyRkp | *Phytobacter ursingii* | Pu-PT4b | BHFAHK_00232 | BAC0536\|oxyRkp\|tr\|C4WZN6\|C4WZN6_KLE | 97.705 | 305 | 7 | 0 | 1 | 305 | 1 | 305 | 0 | 611 | 100 | BAC0536\|oxyRkp\|tr\|C4WZN6\|C4WZN6_KLEP |
| 4660_chromosome | phoB | *Phytobacter ursingii* | Pu-PT4b | BHFAHK_03349 | BAC0530\|phoB\|tr\|C4X6T6\|C4X6T6_KLEPN | 90.09 | 222 | 22 | 0 | 1 | 222 | 15 | 236 | 3,88E-134 | 412 | 99 | BAC0530\|phoB\|tr\|C4X6T6\|C4X6T6_KLEPN |
| 4660_chromosome | phoR | *Phytobacter ursingii* | Pu-PT4b | BHFAHK_03350 | BAC0531\|phoR\|tr\|C4X6T5\|C4X6T5_KLEPN | 81.172 | 478 | 89 | 1 | 1 | 477 | 5 | 482 | 0 | 823 | 99 | BAC0531\|phoR\|tr\|C4X6T5\|C4X6T5_KLEPN |
| 4660_chromosome | pitA | *Phytobacter ursingii* | Pu-PT4b | BHFAHK_00015 | BAC0312\|pitA\|sp\|P0AFJ7\|PITA_ECOLI | 85.772 | 499 | 70 | 1 | 1 | 498 | 1 | 499 | 0 | 848 | 100 | BAC0312\|pitA\|sp\|P0AFJ7\|PITA_ECOLI |
| 4660_chromosome | pitA | *Phytobacter ursingii* | Pu-PT4b | BHFAHK_05463 | BAC0312\|pitA\|sp\|P0AFJ7\|PITA_ECOLI | 85.772 | 499 | 70 | 1 | 1 | 498 | 1 | 499 | 0 | 848 | 100 | BAC0312\|pitA\|sp\|P0AFJ7\|PITA_ECOLI |
| 4660_chromosome | pitA | *Phytobacter ursingii* | Pu-PT4b | BHFAHK_05536 | BAC0312\|pitA\|sp\|P0AFJ7\|PITA_ECOLI | 85.571 | 499 | 71 | 1 | 1 | 498 | 1 | 499 | 0 | 845 | 100 | BAC0312\|pitA\|sp\|P0AFJ7\|PITA_ECOLI |
| 4660_chromosome | pstA | *Phytobacter ursingii* | Pu-PT4b | BHFAHK_05152 | BAC0315\|pstA\|sp\|P07654\|PSTA_ECOLI | 91.186 | 295 | 26 | 0 | 1 | 295 | 1 | 295 | 0 | 541 | 100 | BAC0315\|pstA\|sp\|P07654\|PSTA_ECOLI |
| 4660_chromosome | pstB | *Phytobacter ursingii* | Pu-PT4b | BHFAHK_05153 | BAC0316\|pstB\|sp\|P0AAH0\|PSTB_ECOLI | 97.276 | 257 | 7 | 0 | 1 | 257 | 1 | 257 | 0 | 526 | 100 | BAC0316\|pstB\|sp\|P0AAH0\|PSTB_ECOLI |
| 4660_chromosome | pstC | *Phytobacter ursingii* | Pu-PT4b | BHFAHK_05151 | BAC0317\|pstC\|sp\|P0AGH8\|PSTC_ECOLI | 94.671 | 319 | 17 | 0 | 1 | 319 | 1 | 319 | 0 | 593 | 100 | BAC0317\|pstC\|sp\|P0AGH8\|PSTC_ECOLI |
| 4660_chromosome | pstS | *Phytobacter ursingii* | Pu-PT4b | BHFAHK_05150 | BAC0318\|pstS\|sp\|P0AG82\|PSTS_ECOLI | 87.861 | 346 | 42 | 0 | 1 | 346 | 1 | 346 | 0 | 602 | 100 | BAC0318\|pstS\|sp\|P0AG82\|PSTS_ECOLI |
| 4660_chromosome | rcnR/yohL | *Phytobacter ursingii* | Pu-PT4b | BHFAHK_04227 | BAC0332\|rcnR/yohL\|sp\|P64530\|RCNR_ECO | 87.778 | 90 | 11 | 0 | 1 | 90 | 1 | 90 | 2,35E-39 | 161 | 100 | BAC0332\|rcnR/yohL\|sp\|P64530\|RCNR_ECOL |
| 4660_chromosome | robA | *Phytobacter ursingii* | Pu-PT4b | BHFAHK_00854 | BAC0334\|robA\|sp\|P0ACI0\|ROB_ECOLI | 82.007 | 289 | 52 | 0 | 1 | 289 | 1 | 289 | 0 | 498 | 100 | BAC0334\|robA\|sp\|P0ACI0\|ROB_ECOLI |

| | | | | | | | | | | | | | | | | | | |
|---|---|---|---|---|---|---|---|---|---|---|---|---|---|---|---|---|---|---|
| 4660_chromosome | rpoS | *Phytobacter ursingii* | Pu-PT4b | | BHFAHK_04445 | BAC0335\|rpoS\|sp\|P35540\|RPOS_SHIFL | 98.788 | 330 | 4 | 0 | 1 | 330 | 1 | 330 | 0 | 652 | 100 | BAC0335\|rpoS\|sp\|P35540\|RPOS_SHIFL |
| 4660_chromosome | smdA | *Phytobacter ursingii* | Pu-PT4b | | BHFAHK_01318 | BAC0353\|smdA\|tr\|A7VN01\|A7VN01_SERMA | 81.431 | 587 | 109 | 0 | 1 | 587 | 1 | 587 | 0 | 954 | 100 | BAC0353\|smdA\|tr\|A7VN01\|A7VN01_SERMA |
| 4660_chromosome | sodA | *Phytobacter ursingii* | Pu-PT4b | | BHFAHK_00181 | BAC0368\|sodA\|sp\|P00448\|SODM_ECOLI | 97.087 | 206 | 6 | 0 | 1 | 206 | 1 | 206 | 1,32E-136 | 417 | 100 | BAC0368\|sodA\|sp\|P00448\|SODM_ECOLI |
| 4660_chromosome | sodB | *Phytobacter ursingii* | Pu-PT4b | | BHFAHK_03182 | BAC0707\|sodB\|sp\|P0AGD3\|SODF_ECOLI | 90.674 | 193 | 18 | 0 | 1 | 193 | 1 | 193 | 4.61e-133 | 366 | 100 | BAC0707\|sodB\|sp\|P0AGD3\|SODF_ECOLI |
| 4660_chromosome | soxR | *Phytobacter ursingii* | Pu-PT4b | | BHFAHK_00540 | BAC0370\|soxR\|sp\|P0ACS2\|SOXR_ECOLI | 90.132 | 152 | 15 | 0 | 1 | 152 | 1 | 152 | 3.24e-102 | 285 | 100 | BAC0370\|soxR\|sp\|P0ACS2\|SOXR_ECOLI |
| 4660_chromosome | soxS | *Phytobacter ursingii* | Pu-PT4b | | BHFAHK_00539 | BAC0371\|soxS\|sp\|P0A9E2\|SOXS_ECOLI | 90.476 | 105 | 10 | 0 | 1 | 105 | 1 | 105 | 4.9e-69 | 197 | 98 | BAC0371\|soxS\|sp\|P0A9E2\|SOXS_ECOLI |
| 4660_chromosome | sugE | *Phytobacter ursingii* | Pu-PT4b | | BHFAHK_00597 | BAC0378\|sugE\|sp\|P69937\|SUGE_ECOLI | 87.5 | 104 | 13 | 0 | 1 | 104 | 1 | 104 | 2.53e-59 | 172 | 99 | BAC0378\|sugE\|sp\|P69937\|SUGE_ECOLI |
| 4660_chromosome | tolC | *Phytobacter ursingii* | Pu-PT4b | | BHFAHK_04740 | BAC0393\|tolC\|sp\|P02930\|TOLC_ECOLI | 86.777 | 484 | 60 | 2 | 1 | 480 | 1 | 484 | 0 | 823 | 99 | BAC0393\|tolC\|sp\|P02930\|TOLC_ECOLI |
| 4660_chromosome | ychH | *Phytobacter ursingii* | Pu-PT4b | | BHFAHK_02478 | BAC0434\|ychH\|sp\|P0AB49\|YCHH_ECOLI | 86.957 | 92 | 11 | 1 | 1 | 91 | 1 | 92 | 1,89E-30 | 139 | 100 | BAC0434\|ychH\|sp\|P0AB49\|YCHH_ECOLI |
| 4660_chromosome | yieF | *Phytobacter ursingii* | Pu-PT4b | | BHFAHK_05159 | BAC0541\|yieF\|sp\|P0AGE6\|YIEF_ECOLI | 83.422 | 187 | 31 | 0 | 1 | 187 | 1 | 187 | 8,88E-103 | 327 | 99 | BAC0541\|yieF\|sp\|P0AGE6\|YIEF_ECOLI |
| 4660_chromosome | zntR/yhdM | *Phytobacter ursingii* | Pu-PT4b | | BHFAHK_05075 | BAC0462\|zntR/yhdM\|sp\|P0ACS5\|ZNTR_ECO | 86.429 | 140 | 19 | 0 | 1 | 140 | 1 | 140 | 8.27e-91 | 255 | 99 | BAC0462\|zntR/yhdM\|sp\|P0ACS5\|ZNTR_ECO |
| 4660_chromosome | znuB/yebI | *Phytobacter ursingii* | Pu-PT4b | | BHFAHK_02177 | BAC0464\|znuB/yebI\|sp\|P39832\|ZNUB_ECOL | 92.337 | 261 | 20 | 0 | 1 | 261 | 1 | 261 | 7,69E-158 | 475 | 100 | BAC0464\|znuB/yebI\|sp\|P39832\|ZNUB_ECOL |
| 4660_chromosome | znuC/yebM | *Phytobacter ursingii* | Pu-PT4b | | BHFAHK_02178 | BAC0465\|znuC/yebM\|sp\|P0A9X1\|ZNUC_EC | 88 | 250 | 30 | 0 | 1 | 250 | 1 | 250 | 6,78E-149 | 449 | 99 | BAC0465\|znuC/yebM\|sp\|P0A9X1\|ZNUC_ECO |
| 4660_chromosome | zraR/hydH | *Phytobacter ursingii* | Pu-PT4b | | BHFAHK_00456 | BAC0467\|zraR/hydH\|sp\|P14375\|ZRAR_ECO | 82.432 | 444 | 74 | 2 | 1 | 443 | 1 | 441 | 0 | 736 | 100 | BAC0467\|zraR/hydH\|sp\|P14375\|ZRAR_ECOL |
| 4660_chromosome | zupT/ygiE | *Phytobacter ursingii* | Pu-PT4b | | BHFAHK_04744 | BAC0469\|zupT/ygiE\|sp\|P0A8H3\|ZUPT_ECO | 88.803 | 259 | 27 | 1 | 1 | 259 | 1 | 257 | 1,59E-140 | 431 | 100 | BAC0469\|zupT/ygiE\|sp\|P0A8H3\|ZUPT_ECOL |
| 4660_chromosome | zur/yjbK | *Phytobacter ursingii* | Pu-PT4b | | BHFAHK_00522 | BAC0470\|zur/yjbK\|sp\|P0AC51\|ZUR_ECOLI | 88.304 | 171 | 20 | 0 | 1 | 171 | 1 | 171 | 1.9e-114 | 317 | 100 | BAC0470\|zur/yjbK\|sp\|P0AC51\|ZUR_ECOLI |
| 4660_plasmid_AA831 | arsA | *Phytobacter ursingii* | Pu-PT4b | 9 | ILEDLD_0132 | BAC0030\|arsA\|sp\|P52145\|ARSA2_ECOLX | 99.142 | 583 | 5 | 0 | 1 | 583 | 1 | 583 | 0 | 1181 | 100 | BAC0030\|arsA\|sp\|P52145\|ARSA2_ECOLX |
| 4660_plasmid_AA831 | arsB | *Phytobacter ursingii* | Pu-PT4b | 9 | ILEDLD_0131 | BAC0576\|arsB\|sp\|P52146\|ARSB2_ECOLX | 99.534 | 429 | 2 | 0 | 1 | 429 | 1 | 429 | 0 | 822 | 100 | BAC0576\|arsB\|sp\|P52146\|ARSB2_ECOLX |
| 4660_plasmid_AA831 | arsC | *Phytobacter ursingii* | Pu-PT4b | 9 | ILEDLD_0130 | BAC0583\|arsC\|sp\|P52147\|ARSC2_ECOLX | 99.291 | 141 | 1 | 0 | 1 | 141 | 1 | 141 | 1.43e-102 | 285 | 100 | BAC0583\|arsC\|sp\|P52147\|ARSC2_ECOLX |
| 4660_plasmid_AA831 | arsD | *Phytobacter ursingii* | Pu-PT4b | 9 | ILEDLD_0133 | BAC0587\|arsD\|sp\|P52148\|ARSD2_ECOLX | 98.333 | 120 | 2 | 0 | 1 | 120 | 1 | 120 | 1,76E-71 | 245 | 100 | BAC0587\|arsD\|sp\|P52148\|ARSD2_ECOLX |
| 4660_plasmid_AA831 | arsR | *Phytobacter ursingii* | Pu-PT4b | 9 | ILEDLD_0134 | BAC0591\|arsR\|sp\|P52144\|ARSR2_ECOLX | 100 | 117 | 0 | 0 | 1 | 117 | 1 | 117 | 2.09e-84 | 237 | 100 | BAC0591\|arsR\|sp\|P52144\|ARSR2_ECOLX |
| 4660_plasmid_AA831 | merA | *Phytobacter ursingii* | Pu-PT4b | 9 | ILEDLD_0009 | sp\|P94702\|MERA_ENTAG | 99.643 | 561 | 2 | 0 | 1 | 561 | 1 | 561 | 0 | 1133 | 100 | sp\|P94702\|MERA_ENTAG |
| 4660_plasmid_AA831 | merC | *Phytobacter ursingii* | Pu-PT4b | 9 | ILEDLD_0010 | BAC0664\|merC\|tr\|O66048\|O66048_PSEST | 80.142 | 141 | 28 | 0 | 1 | 141 | 1 | 141 | 2,01E-63 | 226 | 100 | BAC0664\|merC\|tr\|O66048\|O66048_PSEST |
| 4660_plasmid_AA831 | merD | *Phytobacter ursingii* | Pu-PT4b | 9 | ILEDLD_0008 | sp\|P0A2Q7\|MERD_ENTAG | 100 | 121 | 0 | 0 | 1 | 121 | 1 | 121 | 1.72e-83 | 235 | 100 | sp\|P0A2Q7\|MERD_ENTAG |
| 4660_plasmid_AA831 | merE | *Phytobacter ursingii* | Pu-PT4b | 9 | ILEDLD_0007 | BAC0672\|merE\|tr\|Q79BE4\|Q79BE4_PSEST | 96.154 | 78 | 3 | 0 | 1 | 78 | 1 | 78 | 2,00E-51 | 150 | 100 | BAC0672\|merE\|tr\|Q79BE4\|Q79BE4_PSEST |
| 4660_plasmid_AA831 | merP | *Phytobacter ursingii* | Pu-PT4b | 9 | ILEDLD_0011 | sp\|P0A218\|MERP_ENTCL | 100 | 91 | 0 | 0 | 1 | 91 | 1 | 91 | 9,90E-49 | 182 | 100 | sp\|P0A218\|MERP_ENTCL |
| 4660_plasmid_AA831 | merR | *Phytobacter ursingii* | Pu-PT4b | 9 | ILEDLD_0013 | BAC0689\|merR\|tr\|Q934S8\|Q934S8_THIFE | 88.742 | 151 | 17 | 0 | 1 | 151 | 1 | 151 | 1.76e-98 | 275 | 100 | BAC0689\|merR\|tr\|Q934S8\|Q934S8_THIFE |
| 4660_plasmid_AA831 | merT | *Phytobacter ursingii* | Pu-PT4b | 9 | ILEDLD_0012 | sp\|P94700\|MERT_ENTAG | 100 | 126 | 0 | 0 | 1 | 126 | 1 | 126 | 2,49E-73 | 250 | 100 | sp\|P94700\|MERT_ENTAG |
| 4660_plasmid_AA831 | pcoA | *Phytobacter ursingii* | Pu-PT4b | 9 | ILEDLD_0089 | BAC0303\|pcoA\|sp\|Q47452\|PCOA_ECOLX | 100 | 605 | 0 | 0 | 1 | 605 | 1 | 605 | 0 | 1255 | 100 | BAC0303\|pcoA\|sp\|Q47452\|PCOA_ECOLX |
| 4660_plasmid_AA831 | pcoB | *Phytobacter ursingii* | Pu-PT4b | 9 | ILEDLD_0090 | BAC0304\|pcoB\|sp\|Q47453\|PCOB_ECOLX | 99.662 | 296 | 1 | 0 | 1 | 296 | 1 | 296 | 0 | 607 | 100 | BAC0304\|pcoB\|sp\|Q47453\|PCOB_ECOLX |
| 4660_plasmid_AA831 | pcoC | *Phytobacter ursingii* | Pu-PT4b | 9 | ILEDLD_0091 | BAC0305\|pcoC\|sp\|Q47454\|PCOC_ECOLX | 100 | 126 | 0 | 0 | 1 | 126 | 1 | 126 | 1,04E-75 | 256 | 100 | BAC0305\|pcoC\|sp\|Q47454\|PCOC_ECOLX |
| 4660_plasmid_AA831 | pcoD | *Phytobacter ursingii* | Pu-PT4b | 9 | ILEDLD_0092 | BAC0306\|pcoD\|sp\|Q47455\|PCOD_ECOLX | 100 | 309 | 0 | 0 | 1 | 309 | 1 | 309 | 0 | 612 | 100 | BAC0306\|pcoD\|sp\|Q47455\|PCOD_ECOLX |
| 4660_plasmid_AA831 | pcoE | *Phytobacter ursingii* | Pu-PT4b | 9 | ILEDLD_0095 | BAC0307\|pcoE\|sp\|Q47459\|PCOE_ECOLX | 90.972 | 144 | 13 | 0 | 1 | 144 | 1 | 144 | 1.94e-83 | 237 | 100 | BAC0307\|pcoE\|sp\|Q47459\|PCOE_ECOLX |
| 4660_plasmid_AA831 | pcoR | *Phytobacter ursingii* | Pu-PT4b | 9 | ILEDLD_0093 | BAC0308\|pcoR\|sp\|Q47456\|PCOR_ECOLX | 100 | 226 | 0 | 0 | 1 | 226 | 1 | 226 | 6,75E-153 | 457 | 100 | BAC0308\|pcoR\|sp\|Q47456\|PCOR_ECOLX |
| 4660_plasmid_AA831 | pcoS | *Phytobacter ursingii* | Pu-PT4b | 9 | ILEDLD_0094 | BAC0309\|pcoS\|sp\|Q47457\|PCOS_ECOLX | 98.712 | 466 | 6 | 0 | 1 | 466 | 1 | 466 | 0 | 945 | 100 | BAC0309\|pcoS\|sp\|Q47457\|PCOS_ECOLX |
| 4660_plasmid_AA831 | silA | *Phytobacter ursingii* | Pu-PT4b | 9 | ILEDLD_0081 | BAC0341\|silA\|sp\|Q9ZHC9\|SILA_SALTM | 99.141 | 1048 | 9 | 0 | 1 | 1048 | 1 | 1048 | 0 | 2103 | 100 | BAC0341\|silA\|sp\|Q9ZHC9\|SILA_SALTM |
| 4660_plasmid_AA831 | silB | *Phytobacter ursingii* | Pu-PT4b | 9 | ILEDLD_0080 | BAC0342\|silB\|sp\|Q9ZHD0\|SILB_SALTM | 96.047 | 430 | 17 | 0 | 1 | 430 | 1 | 430 | 0 | 857 | 100 | BAC0342\|silB\|sp\|Q9ZHD0\|SILB_SALTM |
| 4660_plasmid_AA831 | silC | *Phytobacter ursingii* | Pu-PT4b | 9 | ILEDLD_0078 | BAC0343\|silC\|sp\|Q9ZHD2\|SILC_SALTM | 96.746 | 461 | 15 | 0 | 1 | 461 | 1 | 461 | 0 | 908 | 100 | BAC0343\|silC\|sp\|Q9ZHD2\|SILC_SALTM |
| 4660_plasmid_AA831 | silE | *Phytobacter ursingii* | Pu-PT4b | 9 | ILEDLD_0075 | BAC0344\|silE\|sp\|Q9Z4N3\|SILE_SALTM | 86.014 | 143 | 20 | 0 | 1 | 143 | 1 | 143 | 3,92E-72 | 248 | 100 | BAC0344\|silE\|sp\|Q9Z4N3\|SILE_SALTM |
| 4660_plasmid_AA831 | silF | *Phytobacter ursingii* | Pu-PT4b | 9 | ILEDLD_0079 | tr\|R4WBT7\|R4WBT7_KLEPN | 97.436 | 117 | 3 | 0 | 1 | 117 | 1 | 117 | 1.37e-82 | 232 | 100 | tr\|R4WBT7\|R4WBT7_KLEPN |
| 4660_plasmid_AA831 | silP | *Phytobacter ursingii* | Pu-PT4b | 9 | ILEDLD_0084 | BAC0346\|silP\|sp\|Q9ZHC7\|SILP_SALTM | 98.403 | 814 | 12 | 1 | 1 | 813 | 11 | 824 | 0 | 1629 | 100 | BAC0346\|silP\|sp\|Q9ZHC7\|SILP_SALTM |
| 4660_plasmid_AA831 | silR | *Phytobacter ursingii* | Pu-PT4b | 9 | ILEDLD_0077 | BAC0347\|silR\|sp\|Q9ZHD3\|SILR_SALTM | 92.982 | 228 | 14 | 2 | 1 | 226 | 1 | 228 | 1,07E-136 | 419 | 100 | BAC0347\|silR\|sp\|Q9ZHD3\|SILR_SALTM |
| 4660_plasmid_AA831 | silS | *Phytobacter ursingii* | Pu-PT4b | 9 | ILEDLD_0076 | BAC0348\|silS\|sp\|Q9ZHD4\|SILS_SALTM | 91.498 | 494 | 38 | 3 | 1 | 490 | 1 | 494 | 0 | 907 | 99 | BAC0348\|silS\|sp\|Q9ZHD4\|SILS_SALTM |
| 487_chromosome | acrA | *Phytobacter diazotrophicus* | Pd-PT1 | | EHOGDJ_04434 | BAC0005\|acrA\|sp\|P0AE06\|ACRA_ECOLI | 84.171 | 398 | 62 | 1 | 1 | 398 | 1 | 397 | 0 | 642 | 100 | BAC0005\|acrA\|sp\|P0AE06\|ACRA_ECOLI |
| 487_chromosome | acrB | *Phytobacter diazotrophicus* | Pd-PT1 | | EHOGDJ_04435 | BAC0006\|acrB\|sp\|P31224\|ACRB_ECOLI | 89.228 | 1049 | 113 | 0 | 1 | 1049 | 1 | 1049 | 0 | 1907 | 100 | BAC0006\|acrB\|sp\|P31224\|ACRB_ECOLI |
| 487_chromosome | acrD | *Phytobacter diazotrophicus* | Pd-PT1 | | EHOGDJ_01447 | BAC0563\|acrD\|tr\|Q8ZN77\|Q8ZN77_SALTY | 90.725 | 1035 | 96 | 0 | 1 | 1035 | 1 | 1035 | 0 | 1945 | 99 | BAC0563\|acrD\|tr\|Q8ZN77\|Q8ZN77_SALTY |
| 487_chromosome | actP/yjcG | *Phytobacter diazotrophicus* | Pd-PT1 | | EHOGDJ_05290 | BAC0564\|actP/yjcG\|sp\|P32705\|ACTP_ECOL | 90.71 | 549 | 51 | 0 | 1 | 549 | 1 | 549 | 0 | 1009 | 100 | BAC0564\|actP/yjcG\|sp\|P32705\|ACTP_ECOLI |
| 487_chromosome | arsB | *Phytobacter diazotrophicus* | Pd-PT1 | | EHOGDJ_03034 | BAC0577\|arsB\|sp\|P74985\|ARSB_YEREN | 90.443 | 429 | 41 | 0 | 1 | 429 | 1 | 429 | 0 | 769 | 100 | BAC0577\|arsB\|sp\|P74985\|ARSB_YEREN |
| 487_chromosome | arsC | *Phytobacter diazotrophicus* | Pd-PT1 | | EHOGDJ_02505 | BAC0584\|arsC\|sp\|O50595\|ARSC_ACIMA | 92.199 | 141 | 11 | 0 | 1 | 141 | 1 | 141 | 3,26E-80 | 269 | 100 | BAC0584\|arsC\|sp\|O50595\|ARSC_ACIMA |
| 487_chromosome | arsC | *Phytobacter diazotrophicus* | Pd-PT1 | | EHOGDJ_03035 | BAC0584\|arsC\|sp\|O50595\|ARSC_ACIMA | 83.688 | 141 | 23 | 0 | 1 | 141 | 1 | 141 | 3,01E-75 | 256 | 100 | BAC0584\|arsC\|sp\|O50595\|ARSC_ACIMA |
| 487_chromosome | arsH | *Phytobacter diazotrophicus* | Pd-PT1 | | EHOGDJ_03032 | BAC0034\|arsH\|tr\|E8PS81\|E8PS81_YERPE | 92.241 | 232 | 18 | 0 | 1 | 232 | 1 | 232 | 7,10E-150 | 450 | 100 | BAC0034\|arsH\|tr\|E8PS81\|E8PS81_YERPE |
| 487_chromosome | arsR | *Phytobacter diazotrophicus* | Pd-PT1 | | EHOGDJ_03033 | BAC0588\|arsR\|tr\|P74986\|P74986_YEREN | 82.178 | 101 | 17 | 1 | 1 | 100 | 1 | 101 | 9.43e-59 | 172 | 94 | BAC0588\|arsR\|tr\|P74986\|P74986_YEREN |
| 487_chromosome | baeR | *Phytobacter diazotrophicus* | Pd-PT1 | | EHOGDJ_01784 | BAC0039\|baeR\|sp\|P69228\|BAER_ECOLI | 93.75 | 240 | 15 | 0 | 1 | 240 | 1 | 240 | 7,63E-154 | 461 | 100 | BAC0039\|baeR\|sp\|P69228\|BAER_ECOLI |
| 487_chromosome | bcr | *Phytobacter diazotrophicus* | Pd-PT1 | | EHOGDJ_01677 | BAC0041\|bcr\|sp\|P28246\|BCR_ECOLI | 85.859 | 396 | 56 | 0 | 1 | 396 | 1 | 396 | 0 | 662 | 99 | BAC0041\|bcr\|sp\|P28246\|BCR_ECOLI |
| 487_chromosome | bhsA/ycfR/com | *Phytobacter diazotrophicus* | Pd-PT1 | | EHOGDJ_02160 | BAC0049\|bhsA/ycfR/comC\|sp\|P0AB40\|BHSA | 81.176 | 85 | 16 | 0 | 1 | 85 | 1 | 85 | 2,21E-31 | 141 | 100 | BAC0049\|bhsA/ycfR/comC\|sp\|P0AB40\|BHSA_ |
| 487_chromosome | copA | *Phytobacter diazotrophicus* | Pd-PT1 | | EHOGDJ_04412 | BAC0725\|copA\|sp\|Q59385\|COPA_ECOLI | 85.252 | 834 | 122 | 1 | 1 | 833 | 1 | 834 | 0 | 1394 | 100 | BAC0725\|copA\|sp\|Q59385\|COPA_ECOLI |
| 487_chromosome | corA | *Phytobacter diazotrophicus* | Pd-PT1 | | EHOGDJ_05463 | BAC0641\|corA\|sp\|P0A2R8\|CORA_SALTY | 95.253 | 316 | 15 | 0 | 1 | 316 | 1 | 316 | 0 | 616 | 100 | BAC0641\|corA\|sp\|P0A2R8\|CORA_SALTY |
| 487_chromosome | corC | *Phytobacter diazotrophicus* | Pd-PT1 | | EHOGDJ_03981 | BAC0088\|corC\|sp\|P0A2L3\|CORC_SALTY | 93.836 | 292 | 17 | 1 | 1 | 291 | 1 | 292 | 0 | 529 | 100 | BAC0088\|corC\|sp\|P0A2L3\|CORC_SALTY |
| 487_chromosome | corD | *Phytobacter diazotrophicus* | Pd-PT1 | | EHOGDJ_04857 | BAC0644\|corD\|sp\|Q56017\|APAG_SALTY | 84.8 | 125 | 19 | 0 | 1 | 125 | 1 | 125 | 2.34e-77 | 220 | 100 | BAC0644\|corD\|sp\|Q56017\|APAG_SALTY |
| 487_chromosome | cpxA | *Phytobacter diazotrophicus* | Pd-PT1 | | EHOGDJ_05585 | BAC0532\|cpxA\|tr\|C4WZK5\|C4WZK5_KLEPN | 94.53 | 457 | 25 | 0 | 1 | 457 | 1 | 457 | 0 | 822 | 100 | BAC0532\|cpxA\|tr\|C4WZK5\|C4WZK5_KLEPN |
| 487_chromosome | cpxR | *Phytobacter diazotrophicus* | Pd-PT1 | | EHOGDJ_05584 | BAC0533\|cpxR\|tr\|C4WZK6\|C4WZK6_KLEPN | 96.121 | 232 | 9 | 0 | 1 | 232 | 1 | 232 | 4.62e-155 | 425 | 100 | BAC0533\|cpxR\|tr\|C4WZK6\|C4WZK6_KLEPN |
| 487_chromosome | cueR/ybbI | *Phytobacter diazotrophicus* | Pd-PT1 | | EHOGDJ_04370 | BAC0105\|cueR/ybbI\|sp\|P0A9G4\|CUER_ECO | 84.328 | 134 | 21 | 0 | 1 | 134 | 1 | 134 | 2.71e-86 | 243 | 97 | BAC0105\|cueR/ybbI\|sp\|P0A9G4\|CUER_ECOL |
| 487_chromosome | cutA | *Phytobacter diazotrophicus* | Pd-PT1 | | EHOGDJ_05202 | BAC0113\|cutA\|sp\|P69488\|CUTA_ECOLI | 80.392 | 102 | 20 | 0 | 6 | 107 | 11 | 112 | 8.94e-61 | 177 | 95 | BAC0113\|cutA\|sp\|P69488\|CUTA_ECOLI |
| 487_chromosome | cutE/lnt | *Phytobacter diazotrophicus* | Pd-PT1 | | EHOGDJ_03982 | BAC0115\|cutE/lnt\|sp\|P23930\|LNT_ECOLI | 83.398 | 512 | 85 | 0 | 1 | 512 | 1 | 512 | 0 | 882 | 100 | BAC0115\|cutE/lnt\|sp\|P23930\|LNT_ECOLI |
| 487_chromosome | dsbA | *Phytobacter diazotrophicus* | Pd-PT1 | | EHOGDJ_05645 | BAC0136\|dsbA\|sp\|P0AEG4\|DSBA_ECOLI | 80.769 | 208 | 39 | 1 | 1 | 207 | 1 | 208 | 3,51E-114 | 360 | 100 | BAC0136\|dsbA\|sp\|P0AEG4\|DSBA_ECOLI |
| 487_chromosome | dsbB | *Phytobacter diazotrophicus* | Pd-PT1 | | EHOGDJ_03318 | BAC0137\|dsbB\|sp\|P0A6M2\|DSBB_ECOLI | 82.955 | 176 | 30 | 0 | 1 | 176 | 1 | 176 | 1.18e-112 | 313 | 100 | BAC0137\|dsbB\|sp\|P0A6M2\|DSBB_ECOLI |
| 487_chromosome | dsbC | *Phytobacter diazotrophicus* | Pd-PT1 | | EHOGDJ_00945 | BAC0138\|dsbC\|sp\|P0AEG6\|DSBC_ECOLI | 82.278 | 237 | 41 | 1 | 1 | 237 | 1 | 236 | 5,42E-135 | 412 | 100 | BAC0138\|dsbC\|sp\|P0AEG6\|DSBC_ECOLI |
| 487_chromosome | emmdR | *Phytobacter diazotrophicus* | Pd-PT1 | | EHOGDJ_01911 | BAC0146\|emmdR\|tr\|D5CJ69\|D5CJ69_ENTC | 89.542 | 459 | 48 | 0 | 1 | 459 | 1 | 459 | 0 | 825 | 99 | BAC0146\|emmdR\|tr\|D5CJ69\|D5CJ69_ENTCC |
| 487_chromosome | emrA | *Phytobacter diazotrophicus* | Pd-PT1 | | EHOGDJ_01213 | BAC0147\|emrA\|sp\|P27303\|EMRA_ECOLI | 83.077 | 390 | 66 | 0 | 1 | 390 | 1 | 390 | 0 | 659 | 100 | BAC0147\|emrA\|sp\|P27303\|EMRA_ECOLI |
| 487_chromosome | emrB | *Phytobacter diazotrophicus* | Pd-PT1 | | EHOGDJ_01212 | BAC0148\|emrB\|sp\|P0AEJ0\|EMRB_ECOLI | 94.024 | 502 | 30 | 0 | 1 | 502 | 1 | 502 | 0 | 939 | 98 | BAC0148\|emrB\|sp\|P0AEJ0\|EMRB_ECOLI |
| 487_chromosome | emrD | *Phytobacter diazotrophicus* | Pd-PT1 | | EHOGDJ_00027 | BAC0149\|emrD\|sp\|P31442\|EMRD_ECOLI | 82.308 | 390 | 69 | 0 | 1 | 390 | 1 | 390 | 0 | 566 | 94 | BAC0149\|emrD\|sp\|P31442\|EMRD_ECOLI |
| 487_chromosome | emrR | *Phytobacter diazotrophicus* | Pd-PT1 | | EHOGDJ_01214 | BAC0559\|emrR\|sp\|P0ACR9\|MPRA_ECOLI | 91.429 | 175 | 15 | 0 | 1 | 175 | 1 | 175 | 1,52E-105 | 335 | 99 | BAC0559\|emrR\|sp\|P0ACR9\|MPRA_ECOLI |
| 487_chromosome | fabI | *Phytobacter diazotrophicus* | Pd-PT1 | | EHOGDJ_02606 | BAC0156\|fabI\|sp\|P0AEK4\|FABI_ECOLI | 93.893 | 262 | 16 | 0 | 1 | 262 | 1 | 262 | 0 | 510 | 100 | BAC0156\|fabI\|sp\|P0AEK4\|FABI_ECOLI |
| 487_chromosome | fieF/yiip | *Phytobacter diazotrophicus* | Pd-PT1 | | EHOGDJ_05582 | BAC0167\|fieF/yiip\|sp\|P69380\|FIEF_ECOLI | 88.356 | 292 | 34 | 0 | 1 | 292 | 1 | 292 | 0 | 516 | 99 | BAC0167\|fieF/yiip\|sp\|P69380\|FIEF_ECOLI |
| 487_chromosome | glpF | *Phytobacter diazotrophicus* | Pd-PT1 | | EHOGDJ_05569 | BAC0181\|glpF\|sp\|P0AER0\|GLPF_ECOLI | 89.362 | 282 | 29 | 1 | 1 | 282 | 1 | 281 | 0 | 515 | 100 | BAC0181\|glpF\|sp\|P0AER0\|GLPF_ECOLI |
| 487_chromosome | ibpA | *Phytobacter diazotrophicus* | Pd-PT1 | | EHOGDJ_00017 | BAC0194\|ibpA\|sp\|P0C054\|IBPA_ECOLI | 94.161 | 137 | 8 | 0 | 1 | 137 | 1 | 137 | 9,34E-80 | 265 | 100 | BAC0194\|ibpA\|sp\|P0C054\|IBPA_ECOLI |
| 487_chromosome | ibpB | *Phytobacter diazotrophicus* | Pd-PT1 | | EHOGDJ_00018 | BAC0195\|ibpB\|sp\|P0C058\|IBPB_ECOLI | 80.986 | 142 | 27 | 0 | 1 | 142 | 1 | 142 | 2,54E-70 | 244 | 100 | BAC0195\|ibpB\|sp\|P0C058\|IBPB_ECOLI |
| 487_chromosome | iclR | *Phytobacter diazotrophicus* | Pd-PT1 | | EHOGDJ_05362 | BAC0196\|iclR\|sp\|P16528\|ICLR_ECOLI | 87.591 | 274 | 34 | 0 | 1 | 274 | 1 | 274 | 0 | 497 | 99 | BAC0196\|iclR\|sp\|P16528\|ICLR_ECOLI |
| 487_chromosome | kexD | *Phytobacter diazotrophicus* | Pd-PT1 | | EHOGDJ_02427 | BAC0492\|kexD\|tr\|A6TA71\|A6TA71_KLEP7 | 85.921 | 1037 | 146 | 0 | 1 | 1037 | 1 | 1037 | 0 | 1835 | 99 | BAC0492\|kexD\|tr\|A6TA71\|A6TA71_KLEP7 |
| 487_chromosome | kpnE | *Phytobacter diazotrophicus* | Pd-PT1 | | EHOGDJ_02525 | BAC0476\|kpnE\|tr\|C4X7Z3\|C4X7Z3_KLEPN | 81.667 | 120 | 22 | 0 | 1 | 120 | 1 | 120 | 1.63e-65 | 189 | 100 | BAC0476\|kpnE\|tr\|C4X7Z3\|C4X7Z3_KLEPN |
| 487_chromosome | kpnF | *Phytobacter diazotrophicus* | Pd-PT1 | | EHOGDJ_02526 | BAC0477\|kpnF\|tr\|C4X7Z4\|C4X7Z4_KLEPN | 83.486 | 109 | 18 | 0 | 1 | 109 | 1 | 109 | 6.4e-63 | 182 | 100 | BAC0477\|kpnF\|tr\|C4X7Z4\|C4X7Z4_KLEPN |
| 487_chromosome | kpnO | *Phytobacter diazotrophicus* | Pd-PT1 | | EHOGDJ_01658 | BAC0529\|kpnO\|tr\|C4XBC3\|C4XBC3_KLEPN | 82.4 | 375 | 54 | 3 | 1 | 373 | 1 | 365 | 0 | 606 | 100 | BAC0529\|kpnO\|tr\|C4XBC3\|C4XBC3_KLEPN |
| 487_chromosome | marA | *Phytobacter diazotrophicus* | Pd-PT1 | | EHOGDJ_02921 | BAC0560\|marA\|sp\|P0ACH5\|MARA_ECOLI | 92.126 | 127 | 10 | 0 | 1 | 127 | 1 | 127 | 2,63E-71 | 245 | 100 | BAC0560\|marA\|sp\|P0ACH5\|MARA_ECOLI |
| 487_chromosome | marR | *Phytobacter diazotrophicus* | Pd-PT1 | | EHOGDJ_02920 | BAC0561\|marR\|sp\|P27245\|MARR_ECOLI | 86.806 | 144 | 19 | 0 | 11 | 154 | 1 | 144 | 8.17e-94 | 263 | 94 | BAC0561\|marR\|sp\|P27245\|MARR_ECOLI |
| 487_chromosome | mdfA/cmr | *Phytobacter diazotrophicus* | Pd-PT1 | | EHOGDJ_03782 | BAC0208\|mdfA/cmr\|sp\|P0AEY8\|MDFA_ECO | 87.286 | 409 | 52 | 0 | 1 | 409 | 1 | 409 | 0 | 716 | 99 | BAC0208\|mdfA/cmr\|sp\|P0AEY8\|MDFA_ECOL |
| 487_chromosome | mdtB/yegN | *Phytobacter diazotrophicus* | Pd-PT1 | | EHOGDJ_01788 | BAC0211\|mdtB/yegN\|sp\|P76398\|MDTB_ECO | 90.192 | 1040 | 102 | 0 | 1 | 1040 | 1 | 1040 | 0 | 1837 | 100 | BAC0211\|mdtB/yegN\|sp\|P76398\|MDTB_ECOL |
| 487_chromosome | mdtC/yegO | *Phytobacter diazotrophicus* | Pd-PT1 | | EHOGDJ_01787 | BAC0212\|mdtC/yegO\|sp\|P76399\|MDTC_ECO | 89.561 | 1025 | 107 | 0 | 1 | 1025 | 1 | 1025 | 0 | 1819 | 100 | BAC0212\|mdtC/yegO\|sp\|P76399\|MDTC_ECO |
| 487_chromosome | mdtG/yceE | *Phytobacter diazotrophicus* | Pd-PT1 | | EHOGDJ_02097 | BAC0215\|mdtG/yceE\|sp\|P25744\|MDTG_ECO | 83.168 | 404 | 68 | 0 | 2 | 405 | 5 | 408 | 0 | 660 | 99 | BAC0215\|mdtG/yceE\|sp\|P25744\|MDTG_ECO |
| 487_chromosome | mdtK/ydhE | *Phytobacter diazotrophicus* | Pd-PT1 | | EHOGDJ_02324 | BAC0218\|mdtK/ydhE\|sp\|P37340\|MDTK_ECO | 89.278 | 457 | 49 | 0 | 1 | 457 | 1 | 457 | 0 | 814 | 100 | BAC0218\|mdtK/ydhE\|sp\|P37340\|MDTK_ECOL |
| 487_chromosome | mgtA | *Phytobacter diazotrophicus* | Pd-PT1 | | EHOGDJ_05074 | BAC0087\|mgtA\|sp\|P0ABB8\|ATMA_ECOLI | 85.128 | 901 | 131 | 1 | 1 | 901 | 1 | 898 | 0 | 1600 | 100 | BAC0087\|mgtA\|sp\|P0ABB8\|ATMA_ECOLI |
| 487_chromosome | mntH/yfeP | *Phytobacter diazotrophicus* | Pd-PT1 | | EHOGDJ_01488 | BAC0251\|mntH/yfeP\|sp\|P0A769\|MNTH_ECO | 90.291 | 412 | 40 | 0 | 1 | 412 | 1 | 412 | 0 | 731 | 100 | BAC0251\|mntH/yfeP\|sp\|P0A769\|MNTH_ECOL |

| | | | | | | | | | | | | | | | | | | |
|---|---|---|---|---|---|---|---|---|---|---|---|---|---|---|---|---|---|---|
| 487_chromosome | mntP/yebN | *Phytobacter diazotrophicus* | Pd-PT1 | | EHOGDJ_03345 | BAC0252\|mntP/yebN\|sp\|P76264\|MNTP_EC | 82.796 | 186 | 32 | 0 | 1 | 186 | 1 | 186 | 2.72e-113 | 316 | 99 | BAC0252\|mntP/yebN\|sp\|P76264\|MNTP_ECO |
| 487_chromosome | mntR | *Phytobacter diazotrophicus* | Pd-PT1 | | EHOGDJ_03840 | BAC0253\|mntR\|sp\|P0A9F1\|MNTR_ECOLI | 89.542 | 153 | 15 | 1 | 1 | 152 | 1 | 153 | 6,73E-81 | 269 | 97 | BAC0253\|mntR\|sp\|P0A9F1\|MNTR_ECOLI |
| 487_chromosome | modA | *Phytobacter diazotrophicus* | Pd-PT1 | | EHOGDJ_03898 | BAC0609\|modA\|sp\|P37329\|MODA_ECOLI | 83.529 | 255 | 42 | 0 | 1 | 255 | 1 | 255 | 6.3e-160 | 439 | 99 | BAC0609\|modA\|sp\|P37329\|MODA_ECOLI |
| 487_chromosome | modB | *Phytobacter diazotrophicus* | Pd-PT1 | | EHOGDJ_03897 | BAC0610\|modB\|sp\|P0AF01\|MODB_ECOLI | 91.703 | 229 | 19 | 0 | 1 | 229 | 1 | 229 | 1.23e-140 | 388 | 100 | BAC0610\|modB\|sp\|P0AF01\|MODB_ECOLI |
| 487_chromosome | modC | *Phytobacter diazotrophicus* | Pd-PT1 | | EHOGDJ_03896 | BAC0611\|modC\|sp\|P09833\|MODC_ECOLI | 85.795 | 352 | 50 | 0 | 1 | 352 | 1 | 352 | 0 | 583 | 100 | BAC0611\|modC\|sp\|P09833\|MODC_ECOLI |
| 487_chromosome | modE | *Phytobacter diazotrophicus* | Pd-PT1 | | EHOGDJ_03901 | BAC0608\|modE\|sp\|P0A9G8\|MODE_ECOLI | 82.061 | 262 | 47 | 0 | 1 | 262 | 1 | 262 | 1.69e-141 | 393 | 100 | BAC0608\|modE\|sp\|P0A9G8\|MODE_ECOLI |
| 487_chromosome | nfsA | *Phytobacter diazotrophicus* | Pd-PT1 | | EHOGDJ_03766 | BAC0540\|nfsA\|sp\|P17117\|NFSA_ECOLI | 81.667 | 240 | 44 | 0 | 1 | 240 | 1 | 240 | 3,13E-128 | 398 | 100 | BAC0540\|nfsA\|sp\|P17117\|NFSA_ECOLI |
| 487_chromosome | nikA | *Phytobacter diazotrophicus* | Pd-PT1 | | EHOGDJ_00315 | BAC0270\|nikA\|sp\|P33590\|NIKA_ECOLI | 80.88 | 523 | 100 | 0 | 1 | 523 | 2 | 524 | 0 | 899 | 100 | BAC0270\|nikA\|sp\|P33590\|NIKA_ECOLI |
| 487_chromosome | nikB | *Phytobacter diazotrophicus* | Pd-PT1 | | EHOGDJ_00314 | BAC0271\|nikB\|sp\|P33591\|NIKB_ECOLI | 84.076 | 314 | 50 | 0 | 1 | 314 | 1 | 314 | 0 | 548 | 100 | BAC0271\|nikB\|sp\|P33591\|NIKB_ECOLI |
| 487_chromosome | nikC | *Phytobacter diazotrophicus* | Pd-PT1 | | EHOGDJ_00313 | BAC0272\|nikC\|sp\|P0AFA9\|NIKC_ECOLI | 84.477 | 277 | 43 | 0 | 1 | 277 | 1 | 277 | 5.59e-163 | 449 | 100 | BAC0272\|nikC\|sp\|P0AFA9\|NIKC_ECOLI |
| 487_chromosome | nikR | *Phytobacter diazotrophicus* | Pd-PT1 | | EHOGDJ_00310 | BAC0275\|nikR\|sp\|P0A6Z6\|NIKR_ECOLI | 81.818 | 132 | 24 | 0 | 1 | 132 | 1 | 132 | 2.55e-68 | 198 | 89 | BAC0275\|nikR\|sp\|P0A6Z6\|NIKR_ECOLI |
| 487_chromosome | oqxA | *Phytobacter diazotrophicus* | Pd-PT1 | | EHOGDJ_03209 | BAC0294\|oqxA\|tr\|Q69HW3\|Q69HW3_ECOL | 90.537 | 391 | 37 | 0 | 1 | 391 | 1 | 391 | 0 | 684 | 100 | BAC0294\|oqxA\|tr\|Q69HW3\|Q69HW3_ECOLX |
| 487_chromosome | oqxB | *Phytobacter diazotrophicus* | Pd-PT1 | | EHOGDJ_03210 | BAC0295\|oqxB\|tr\|Q69HW2\|Q69HW2_ECOL | 96.952 | 1050 | 32 | 0 | 1 | 1050 | 1 | 1050 | 0 | 2056 | 100 | BAC0295\|oqxB\|tr\|Q69HW2\|Q69HW2_ECOLX |
| 487_chromosome | ostA/lptD | *Phytobacter diazotrophicus* | Pd-PT1 | | EHOGDJ_04853 | BAC0296\|ostA/lptD\|sp\|P31554\|LPTD_ECOLI | 82.398 | 784 | 134 | 3 | 9 | 788 | 1 | 784 | 0 | 1366 | 99 | BAC0296\|ostA/lptD\|sp\|P31554\|LPTD_ECOLI |
| 487_chromosome | oxyRkp | *Phytobacter diazotrophicus* | Pd-PT1 | | EHOGDJ_05531 | BAC0536\|oxyRkp\|tr\|C4WZN6\|C4WZN6_KLE | 97.705 | 305 | 7 | 0 | 1 | 305 | 1 | 305 | 0 | 611 | 100 | BAC0536\|oxyRkp\|tr\|C4WZN6\|C4WZN6_KLE |
| 487_chromosome | pcoA | *Phytobacter diazotrophicus* | Pd-PT1 | | EHOGDJ_02032 | BAC0303\|pcoA\|sp\|Q47452\|PCOA_ECOLX | 100 | 605 | 0 | 0 | 1 | 605 | 1 | 605 | 0 | 1255 | 100 | BAC0303\|pcoA\|sp\|Q47452\|PCOA_ECOLX |
| 487_chromosome | pcoB | *Phytobacter diazotrophicus* | Pd-PT1 | | EHOGDJ_02033 | BAC0304\|pcoB\|sp\|Q47453\|PCOB_ECOLX | 100 | 296 | 0 | 0 | 3 | 298 | 1 | 296 | 0 | 609 | 99 | BAC0304\|pcoB\|sp\|Q47453\|PCOB_ECOLX |
| 487_chromosome | pcoC | *Phytobacter diazotrophicus* | Pd-PT1 | | EHOGDJ_02034 | BAC0305\|pcoC\|sp\|Q47454\|PCOC_ECOLX | 100 | 126 | 0 | 0 | 1 | 126 | 1 | 126 | 1,04E-75 | 256 | 100 | BAC0305\|pcoC\|sp\|Q47454\|PCOC_ECOLX |
| 487_chromosome | pcoD | *Phytobacter diazotrophicus* | Pd-PT1 | | EHOGDJ_02035 | BAC0306\|pcoD\|sp\|Q47455\|PCOD_ECOLX | 99.676 | 309 | 1 | 0 | 1 | 309 | 1 | 309 | 0 | 611 | 100 | BAC0306\|pcoD\|sp\|Q47455\|PCOD_ECOLX |
| 487_chromosome | pcoE | *Phytobacter diazotrophicus* | Pd-PT1 | | EHOGDJ_02038 | BAC0307\|pcoE\|sp\|Q47459\|PCOE_ECOLX | 90.972 | 144 | 13 | 0 | 1 | 144 | 1 | 144 | 1.94e-83 | 237 | 100 | BAC0307\|pcoE\|sp\|Q47459\|PCOE_ECOLX |
| 487_chromosome | pcoR | *Phytobacter diazotrophicus* | Pd-PT1 | | EHOGDJ_02036 | BAC0308\|pcoR\|sp\|Q47456\|PCOR_ECOLX | 99.558 | 226 | 1 | 0 | 1 | 226 | 1 | 226 | 4.31e-167 | 455 | 100 | BAC0308\|pcoR\|sp\|Q47456\|PCOR_ECOLX |
| 487_chromosome | pcoS | *Phytobacter diazotrophicus* | Pd-PT1 | | EHOGDJ_02037 | BAC0309\|pcoS\|sp\|Q47457\|PCOS_ECOLX | 98.712 | 466 | 6 | 0 | 1 | 466 | 1 | 466 | 0 | 945 | 100 | BAC0309\|pcoS\|sp\|Q47457\|PCOS_ECOLX |
| 487_chromosome | phoB | *Phytobacter diazotrophicus* | Pd-PT1 | | EHOGDJ_02178 | BAC0530\|phoB\|tr\|C4X6T6\|C4X6T6_KLEPN | 90.991 | 222 | 20 | 0 | 1 | 222 | 15 | 236 | 3,26E-136 | 417 | 99 | BAC0530\|phoB\|tr\|C4X6T6\|C4X6T6_KLEPN |
| 487_chromosome | phoR | *Phytobacter diazotrophicus* | Pd-PT1 | | EHOGDJ_02177 | BAC0531\|phoR\|tr\|C4X6T5\|C4X6T5_KLEPN | 81.59 | 478 | 87 | 1 | 1 | 477 | 5 | 482 | 0 | 827 | 99 | BAC0531\|phoR\|tr\|C4X6T5\|C4X6T5_KLEPN |
| 487_chromosome | pitA | *Phytobacter diazotrophicus* | Pd-PT1 | | EHOGDJ_00263 | BAC0312\|pitA\|sp\|P0AFJ7\|PITA_ECOLI | 86.172 | 499 | 68 | 1 | 1 | 498 | 1 | 499 | 0 | 848 | 100 | BAC0312\|pitA\|sp\|P0AFJ7\|PITA_ECOLI |
| 487_chromosome | pstA | *Phytobacter diazotrophicus* | Pd-PT1 | | EHOGDJ_05686 | BAC0315\|pstA\|sp\|P07654\|PSTA_ECOLI | 91.525 | 295 | 25 | 0 | 1 | 295 | 1 | 295 | 0 | 544 | 100 | BAC0315\|pstA\|sp\|P07654\|PSTA_ECOLI |
| 487_chromosome | pstB | *Phytobacter diazotrophicus* | Pd-PT1 | | EHOGDJ_05687 | BAC0316\|pstB\|sp\|P0AAH0\|PSTB_ECOLI | 97.276 | 257 | 7 | 0 | 1 | 257 | 1 | 257 | 0 | 526 | 100 | BAC0316\|pstB\|sp\|P0AAH0\|PSTB_ECOLI |
| 487_chromosome | pstC | *Phytobacter diazotrophicus* | Pd-PT1 | | EHOGDJ_05685 | BAC0317\|pstC\|sp\|P0AGH8\|PSTC_ECOLI | 94.984 | 319 | 16 | 0 | 1 | 319 | 1 | 319 | 0 | 594 | 100 | BAC0317\|pstC\|sp\|P0AGH8\|PSTC_ECOLI |
| 487_chromosome | pstS | *Phytobacter diazotrophicus* | Pd-PT1 | | EHOGDJ_05684 | BAC0318\|pstS\|sp\|P0AG82\|PSTS_ECOLI | 87.861 | 346 | 42 | 0 | 1 | 346 | 1 | 346 | 0 | 602 | 100 | BAC0318\|pstS\|sp\|P0AG82\|PSTS_ECOLI |
| 487_chromosome | rcnR/yohL | *Phytobacter diazotrophicus* | Pd-PT1 | | EHOGDJ_01337 | BAC0332\|rcnR/yohL\|sp\|P64530\|RCNR_EC | 87.778 | 90 | 11 | 0 | 1 | 90 | 1 | 90 | 2,23E-39 | 161 | 100 | BAC0332\|rcnR/yohL\|sp\|P64530\|RCNR_ECOL |
| 487_chromosome | robA | *Phytobacter diazotrophicus* | Pd-PT1 | | EHOGDJ_04930 | BAC0334\|robA\|sp\|P0ACI0\|ROB_ECOLI | 81.315 | 289 | 54 | 0 | 1 | 289 | 1 | 289 | 2,26E-164 | 494 | 100 | BAC0334\|robA\|sp\|P0ACI0\|ROB_ECOLI |
| 487_chromosome | rpoS | *Phytobacter diazotrophicus* | Pd-PT1 | | EHOGDJ_01119 | BAC0335\|rpoS\|sp\|P35540\|RPOS_SHIFL | 98.788 | 330 | 4 | 0 | 1 | 330 | 1 | 330 | 0 | 652 | 100 | BAC0335\|rpoS\|sp\|P35540\|RPOS_SHIFL |
| 487_chromosome | silA | *Phytobacter diazotrophicus* | Pd-PT1 | | EHOGDJ_02025 | BAC0341\|silA\|sp\|Q9ZHC9\|SILA_SALTM | 99.332 | 1048 | 7 | 0 | 1 | 1048 | 1 | 1048 | 0 | 2106 | 100 | BAC0341\|silA\|sp\|Q9ZHC9\|SILA_SALTM |
| 487_chromosome | silB | *Phytobacter diazotrophicus* | Pd-PT1 | | EHOGDJ_02024 | BAC0342\|silB\|sp\|Q9ZHD0\|SILB_SALTM | 96.279 | 430 | 16 | 0 | 1 | 430 | 1 | 430 | 0 | 858 | 100 | BAC0342\|silB\|sp\|Q9ZHD0\|SILB_SALTM |
| 487_chromosome | silC | *Phytobacter diazotrophicus* | Pd-PT1 | | EHOGDJ_02022 | BAC0343\|silC\|sp\|Q9ZHD2\|SILC_SALTM | 96.746 | 461 | 15 | 0 | 1 | 461 | 1 | 461 | 0 | 908 | 100 | BAC0343\|silC\|sp\|Q9ZHD2\|SILC_SALTM |
| 487_chromosome | silE | *Phytobacter diazotrophicus* | Pd-PT1 | | EHOGDJ_02019 | BAC0344\|silE\|sp\|Q9Z4N3\|SILE_SALTM | 80.42 | 143 | 28 | 0 | 1 | 143 | 1 | 143 | 1.19e-84 | 239 | 100 | BAC0344\|silE\|sp\|Q9Z4N3\|SILE_SALTM |
| 487_chromosome | silF | *Phytobacter diazotrophicus* | Pd-PT1 | | EHOGDJ_02023 | tr\|R4WBT7\|R4WBT7_KLEPN | 97.436 | 117 | 3 | 0 | 1 | 117 | 1 | 117 | 1.37e-82 | 232 | 100 | tr\|R4WBT7\|R4WBT7_KLEPN |
| 487_chromosome | silP | *Phytobacter diazotrophicus* | Pd-PT1 | | EHOGDJ_02027 | BAC0346\|silP\|sp\|Q9ZHC7\|SILP_SALTM | 98.157 | 814 | 14 | 1 | 1 | 813 | 11 | 824 | 0 | 1625 | 100 | BAC0346\|silP\|sp\|Q9ZHC7\|SILP_SALTM |
| 487_chromosome | silR | *Phytobacter diazotrophicus* | Pd-PT1 | | EHOGDJ_02021 | BAC0347\|silR\|sp\|Q9ZHD3\|SILR_SALTM | 92.982 | 228 | 14 | 2 | 1 | 226 | 1 | 228 | 1,07E-136 | 419 | 100 | BAC0347\|silR\|sp\|Q9ZHD3\|SILR_SALTM |
| 487_chromosome | silS | *Phytobacter diazotrophicus* | Pd-PT1 | | EHOGDJ_02020 | BAC0348\|silS\|sp\|Q9ZHD4\|SILS_SALTM | 92.713 | 494 | 32 | 3 | 1 | 490 | 1 | 494 | 0 | 922 | 99 | BAC0348\|silS\|sp\|Q9ZHD4\|SILS_SALTM |
| 487_chromosome | smdA | *Phytobacter diazotrophicus* | Pd-PT1 | | EHOGDJ_04466 | BAC0353\|smdA\|tr\|A7VN01\|A7VN01_SERMA | 81.261 | 587 | 110 | 0 | 1 | 587 | 1 | 587 | 0 | 951 | 100 | BAC0353\|smdA\|tr\|A7VN01\|A7VN01_SERMA |
| 487_chromosome | sodA | *Phytobacter diazotrophicus* | Pd-PT1 | | EHOGDJ_05589 | BAC0368\|sodA\|sp\|P00448\|SODM_ECOLI | 97.087 | 206 | 6 | 0 | 1 | 206 | 1 | 206 | 1,32E-136 | 417 | 100 | BAC0368\|sodA\|sp\|P00448\|SODM_ECOLI |
| 487_chromosome | sodB | *Phytobacter diazotrophicus* | Pd-PT1 | | EHOGDJ_02335 | BAC0707\|sodB\|sp\|P0AGD3\|SODF_ECOLI | 90.674 | 193 | 18 | 0 | 1 | 193 | 1 | 193 | 2,05E-117 | 367 | 100 | BAC0707\|sodB\|sp\|P0AGD3\|SODF_ECOLI |
| 487_chromosome | soxR | *Phytobacter diazotrophicus* | Pd-PT1 | | EHOGDJ_05300 | BAC0370\|soxR\|sp\|P0ACS2\|SOXR_ECOLI | 88.816 | 152 | 17 | 0 | 1 | 152 | 1 | 152 | 7,89E-86 | 281 | 100 | BAC0370\|soxR\|sp\|P0ACS2\|SOXR_ECOLI |
| 487_chromosome | soxS | *Phytobacter diazotrophicus* | Pd-PT1 | | EHOGDJ_05301 | BAC0371\|soxS\|sp\|P0A9E2\|SOXS_ECOLI | 90.476 | 105 | 10 | 0 | 1 | 105 | 1 | 105 | 3.8e-69 | 197 | 98 | BAC0371\|soxS\|sp\|P0A9E2\|SOXS_ECOLI |
| 487_chromosome | sugE | *Phytobacter diazotrophicus* | Pd-PT1 | | EHOGDJ_05187 | BAC0378\|sugE\|sp\|P69937\|SUGE_ECOLI | 87.5 | 104 | 13 | 0 | 1 | 104 | 1 | 104 | 3.32e-59 | 172 | 99 | BAC0378\|sugE\|sp\|P69937\|SUGE_ECOLI |
| 487_chromosome | tolC | *Phytobacter diazotrophicus* | Pd-PT1 | | EHOGDJ_00774 | BAC0393\|tolC\|sp\|P02930\|TOLC_ECOLI | 86.57 | 484 | 61 | 2 | 1 | 480 | 1 | 484 | 0 | 825 | 99 | BAC0393\|tolC\|sp\|P02930\|TOLC_ECOLI |
| 487_chromosome | ychH | *Phytobacter diazotrophicus* | Pd-PT1 | | EHOGDJ_03028 | BAC0434\|ychH\|sp\|P0AB49\|YCHH_ECOLI | 88.043 | 92 | 10 | 1 | 1 | 91 | 1 | 92 | 9,57E-32 | 140 | 100 | BAC0434\|ychH\|sp\|P0AB49\|YCHH_ECOLI |
| 487_chromosome | yieF | *Phytobacter diazotrophicus* | Pd-PT1 | | EHOGDJ_05694 | BAC0541\|yieF\|sp\|P0AGE6\|YIEF_ECOLI | 86.631 | 187 | 25 | 0 | 1 | 187 | 1 | 187 | 2.32e-122 | 338 | 99 | BAC0541\|yieF\|sp\|P0AGE6\|YIEF_ECOLI |
| 487_chromosome | zntR/yhdM | *Phytobacter diazotrophicus* | Pd-PT1 | | EHOGDJ_00485 | BAC0462\|zntR/yhdM\|sp\|P0ACS5\|ZNTR_EC | 86.861 | 137 | 18 | 0 | 1 | 137 | 1 | 137 | 9.85e-90 | 252 | 99 | BAC0462\|zntR/yhdM\|sp\|P0ACS5\|ZNTR_ECO |
| 487_chromosome | znuB/yebI | *Phytobacter diazotrophicus* | Pd-PT1 | | EHOGDJ_03390 | BAC0464\|znuB/yebI\|sp\|P39832\|ZNUB_ECO | 93.103 | 261 | 18 | 0 | 1 | 261 | 1 | 261 | 2,35E-158 | 476 | 100 | BAC0464\|znuB/yebI\|sp\|P39832\|ZNUB_ECOL |
| 487_chromosome | znuC/yebM | *Phytobacter diazotrophicus* | Pd-PT1 | | EHOGDJ_03389 | BAC0465\|znuC/yebM\|sp\|P0A9X1\|ZNUC_EC | 88 | 250 | 30 | 0 | 1 | 250 | 1 | 250 | 2,53E-148 | 450 | 99 | BAC0465\|znuC/yebM\|sp\|P0A9X1\|ZNUC_EC |
| 487_chromosome | zraR/hydH | *Phytobacter diazotrophicus* | Pd-PT1 | | EHOGDJ_05379 | BAC0467\|zraR/hydH\|sp\|P14375\|ZRAR_EC | 83.296 | 443 | 72 | 1 | 1 | 443 | 1 | 441 | 0 | 745 | 100 | BAC0467\|zraR/hydH\|sp\|P14375\|ZRAR_ECOL |
| 487_chromosome | zupT/ygiE | *Phytobacter diazotrophicus* | Pd-PT1 | | EHOGDJ_00770 | BAC0469\|zupT/ygiE\|sp\|P0A8H3\|ZUPT_ECO | 88.803 | 259 | 27 | 1 | 1 | 259 | 1 | 257 | 9,00E-142 | 431 | 100 | BAC0469\|zupT/ygiE\|sp\|P0A8H3\|ZUPT_ECOL |
| 487_chromosome | zur/yjbK | *Phytobacter diazotrophicus* | Pd-PT1 | | EHOGDJ_05321 | BAC0470\|zur/yjbK\|sp\|P0AC51\|ZUR_ECOLI | 88.304 | 171 | 20 | 0 | 1 | 171 | 1 | 171 | 2.17e-114 | 317 | 100 | BAC0470\|zur/yjbK\|sp\|P0AC51\|ZUR_ECOLI |
| 487_plasmid_1 | merA | *Phytobacter diazotrophicus* | Pd-PT1 | 1 | DLEGDA_0033 | sp\|P94702\|MERA_ENTAG | 99.465 | 561 | 3 | 0 | 1 | 561 | 1 | 561 | 0 | 1131 | 100 | sp\|P94702\|MERA_ENTAG |
| 487_plasmid_1 | merC | *Phytobacter diazotrophicus* | Pd-PT1 | 1 | DLEGDA_0032 | BAC0664\|merC\|tr\|O66048\|O66048_PSEST | 80.142 | 141 | 28 | 0 | 1 | 141 | 1 | 141 | 2,01E-63 | 226 | 100 | BAC0664\|merC\|tr\|O66048\|O66048_PSEST |
| 487_plasmid_1 | merD | *Phytobacter diazotrophicus* | Pd-PT1 | 1 | DLEGDA_0034 | sp\|P0A2Q7\|MERD_ENTAG | 100 | 121 | 0 | 0 | 1 | 121 | 1 | 121 | 1.72e-83 | 235 | 100 | sp\|P0A2Q7\|MERD_ENTAG |
| 487_plasmid_1 | merE | *Phytobacter diazotrophicus* | Pd-PT1 | 1 | DLEGDA_0035 | BAC0672\|merE\|tr\|Q79BE4\|Q79BE4_PSEST | 96.154 | 78 | 3 | 0 | 1 | 78 | 1 | 78 | 2,00E-51 | 150 | 100 | BAC0672\|merE\|tr\|Q79BE4\|Q79BE4_PSEST |
| 487_plasmid_1 | merP | *Phytobacter diazotrophicus* | Pd-PT1 | 1 | DLEGDA_0031 | sp\|P0A218\|MERP_ENTCL | 100 | 91 | 0 | 0 | 1 | 91 | 1 | 91 | 9,90E-49 | 182 | 100 | sp\|P0A218\|MERP_ENTCL |
| 487_plasmid_1 | merR | *Phytobacter diazotrophicus* | Pd-PT1 | 1 | DLEGDA_0029 | BAC0689\|merR\|tr\|Q934S8\|Q934S8_THIFE | 88.742 | 151 | 17 | 0 | 1 | 151 | 1 | 151 | 1.76e-98 | 275 | 100 | BAC0689\|merR\|tr\|Q934S8\|Q934S8_THIFE |
| 487_plasmid_1 | merT | *Phytobacter diazotrophicus* | Pd-PT1 | 1 | DLEGDA_0030 | sp\|P94700\|MERT_ENTAG | 100 | 120 | 0 | 0 | 2 | 121 | 7 | 126 | 2.75e-84 | 237 | 99 | sp\|P94700\|MERT_ENTAG |
| 487_plasmid_1 | qacEdelta1 | *Phytobacter diazotrophicus* | Pd-PT1 | 1 | DLEGDA_0060 | BAC0323\|qacEdelta1\|tr\|Q7BQY4\|Q7BQY4_ | 100 | 115 | 0 | 0 | 1 | 115 | 1 | 115 | 2,07E-61 | 219 | 100 | BAC0323\|qacEdelta1\|tr\|Q7BQY4\|Q7BQY4_P |
| 5218_chromosome | acrA | *Phytobacter ursingii* | Pu-PT4 | | IBAEHC_05031 | BAC0005\|acrA\|sp\|P0AE06\|ACRA_ECOLI | 84.962 | 399 | 58 | 1 | 1 | 399 | 1 | 397 | 0 | 650 | 100 | BAC0005\|acrA\|sp\|P0AE06\|ACRA_ECOLI |
| 5218_chromosome | acrB | *Phytobacter ursingii* | Pu-PT4 | | IBAEHC_05030 | BAC0006\|acrB\|sp\|P31224\|ACRB_ECOLI | 89.418 | 1049 | 111 | 0 | 1 | 1049 | 1 | 1049 | 0 | 1913 | 100 | BAC0006\|acrB\|sp\|P31224\|ACRB_ECOLI |
| 5218_chromosome | acrD | *Phytobacter ursingii* | Pu-PT4 | | IBAEHC_01816 | BAC0563\|acrD\|tr\|Q8ZN77\|Q8ZN77_SALTY | 90.531 | 1035 | 98 | 0 | 1 | 1035 | 1 | 1035 | 0 | 1940 | 99 | BAC0563\|acrD\|tr\|Q8ZN77\|Q8ZN77_SALTY |
| 5218_chromosome | actP/yjcG | *Phytobacter ursingii* | Pu-PT4 | | IBAEHC_05465 | BAC0564\|actP/yjcG\|sp\|P32705\|ACTP_ECOL | 91.075 | 549 | 49 | 0 | 1 | 549 | 1 | 549 | 0 | 1011 | 100 | BAC0564\|actP/yjcG\|sp\|P32705\|ACTP_ECOLI |
| 5218_chromosome | arsA | *Phytobacter ursingii* | Pu-PT4 | | IBAEHC_03096 | BAC0030\|arsA\|sp\|P52145\|ARSA2_ECOLX | 99.142 | 583 | 5 | 0 | 1 | 583 | 1 | 583 | 0 | 1181 | 100 | BAC0030\|arsA\|sp\|P52145\|ARSA2_ECOLX |
| 5218_chromosome | arsA | *Phytobacter ursingii* | Pu-PT4 | | IBAEHC_03471 | BAC0030\|arsA\|sp\|P52145\|ARSA2_ECOLX | 99.142 | 583 | 5 | 0 | 1 | 583 | 1 | 583 | 0 | 1181 | 100 | BAC0030\|arsA\|sp\|P52145\|ARSA2_ECOLX |
| 5218_chromosome | arsB | *Phytobacter ursingii* | Pu-PT4 | | IBAEHC_03097 | BAC0576\|arsB\|sp\|P52146\|ARSB2_ECOLX | 99.534 | 429 | 2 | 0 | 1 | 429 | 1 | 429 | 0 | 822 | 100 | BAC0576\|arsB\|sp\|P52146\|ARSB2_ECOLX |
| 5218_chromosome | arsB | *Phytobacter ursingii* | Pu-PT4 | | IBAEHC_03470 | BAC0576\|arsB\|sp\|P52146\|ARSB2_ECOLX | 99.534 | 429 | 2 | 0 | 1 | 429 | 1 | 429 | 0 | 822 | 100 | BAC0576\|arsB\|sp\|P52146\|ARSB2_ECOLX |
| 5218_chromosome | arsC | *Phytobacter ursingii* | Pu-PT4 | | IBAEHC_03098 | BAC0583\|arsC\|sp\|P52147\|ARSC2_ECOLX | 99.291 | 141 | 1 | 0 | 1 | 141 | 1 | 141 | 1.43e-102 | 285 | 100 | BAC0583\|arsC\|sp\|P52147\|ARSC2_ECOLX |
| 5218_chromosome | arsC | *Phytobacter ursingii* | Pu-PT4 | | IBAEHC_03469 | BAC0583\|arsC\|sp\|P52147\|ARSC2_ECOLX | 99.291 | 141 | 1 | 0 | 1 | 141 | 1 | 141 | 1.43e-102 | 285 | 100 | BAC0583\|arsC\|sp\|P52147\|ARSC2_ECOLX |
| 5218_chromosome | arsD | *Phytobacter ursingii* | Pu-PT4 | | IBAEHC_03095 | BAC0587\|arsD\|sp\|P52148\|ARSD2_ECOLX | 98.333 | 120 | 2 | 0 | 1 | 120 | 1 | 120 | 1,76E-71 | 245 | 100 | BAC0587\|arsD\|sp\|P52148\|ARSD2_ECOLX |
| 5218_chromosome | arsD | *Phytobacter ursingii* | Pu-PT4 | | IBAEHC_03472 | BAC0587\|arsD\|sp\|P52148\|ARSD2_ECOLX | 98.333 | 120 | 2 | 0 | 1 | 120 | 1 | 120 | 1,76E-71 | 245 | 100 | BAC0587\|arsD\|sp\|P52148\|ARSD2_ECOLX |
| 5218_chromosome | arsR | *Phytobacter ursingii* | Pu-PT4 | | IBAEHC_03094 | BAC0591\|arsR\|sp\|P52144\|ARSR2_ECOLX | 100 | 117 | 0 | 0 | 1 | 117 | 1 | 117 | 2.09e-84 | 237 | 100 | BAC0591\|arsR\|sp\|P52144\|ARSR2_ECOLX |
| 5218_chromosome | arsR | *Phytobacter ursingii* | Pu-PT4 | | IBAEHC_03473 | BAC0591\|arsR\|sp\|P52144\|ARSR2_ECOLX | 100 | 117 | 0 | 0 | 1 | 117 | 1 | 117 | 2.09e-84 | 237 | 100 | BAC0591\|arsR\|sp\|P52144\|ARSR2_ECOLX |
| 5218_chromosome | baeR | *Phytobacter ursingii* | Pu-PT4 | | IBAEHC_02115 | BAC0039\|baeR\|sp\|P69228\|BAER_ECOLI | 93.333 | 240 | 16 | 0 | 1 | 240 | 1 | 240 | 1,82E-151 | 457 | 100 | BAC0039\|baeR\|sp\|P69228\|BAER_ECOLI |
| 5218_chromosome | bcr | *Phytobacter ursingii* | Pu-PT4 | | IBAEHC_02025 | BAC0041\|bcr\|sp\|P28246\|BCR_ECOLI | 86.364 | 396 | 54 | 0 | 1 | 396 | 1 | 396 | 0 | 663 | 99 | BAC0041\|bcr\|sp\|P28246\|BCR_ECOLI |
| 5218_chromosome | bhsA/ycfR/com | *Phytobacter ursingii* | Pu-PT4 | | IBAEHC_02533 | BAC0049\|bhsA/ycfR/comC\|sp\|P0AB40\|BHS | 81.176 | 85 | 16 | 0 | 1 | 85 | 1 | 85 | 8.06e-48 | 142 | 100 | BAC0049\|bhsA/ycfR/comC\|sp\|P0AB40\|BHSA_ |
| 5218_chromosome | copA | *Phytobacter ursingii* | Pu-PT4 | | IBAEHC_05053 | BAC0725\|copA\|sp\|Q59385\|COPA_ECOLI | 84.892 | 834 | 125 | 1 | 1 | 833 | 1 | 834 | 0 | 1397 | 100 | BAC0725\|copA\|sp\|Q59385\|COPA_ECOLI |
| 5218_chromosome | corA | *Phytobacter ursingii* | Pu-PT4 | | IBAEHC_00702 | BAC0641\|corA\|sp\|P0A2R8\|CORA_SALTY | 95.253 | 316 | 15 | 0 | 1 | 316 | 1 | 316 | 0 | 616 | 100 | BAC0641\|corA\|sp\|P0A2R8\|CORA_SALTY |
| 5218_chromosome | corC | *Phytobacter ursingii* | Pu-PT4 | | IBAEHC_04345 | BAC0088\|corC\|sp\|P0A2L3\|CORC_SALTY | 94.178 | 292 | 16 | 1 | 1 | 291 | 1 | 292 | 0 | 529 | 100 | BAC0088\|corC\|sp\|P0A2L3\|CORC_SALTY |
| 5218_chromosome | corD | *Phytobacter ursingii* | Pu-PT4 | | IBAEHC_04602 | BAC0644\|corD\|sp\|Q56017\|APAG_SALTY | 85.6 | 125 | 18 | 0 | 1 | 125 | 1 | 125 | 1,25E-61 | 221 | 100 | BAC0644\|corD\|sp\|Q56017\|APAG_SALTY |
| 5218_chromosome | cpxA | *Phytobacter ursingii* | Pu-PT4 | | IBAEHC_00585 | BAC0532\|cpxA\|tr\|C4WZK5\|C4WZK5_KLEPN | 94.092 | 457 | 27 | 0 | 1 | 457 | 1 | 457 | 0 | 817 | 100 | BAC0532\|cpxA\|tr\|C4WZK5\|C4WZK5_KLEPN |
| 5218_chromosome | cpxR | *Phytobacter ursingii* | Pu-PT4 | | IBAEHC_00586 | BAC0533\|cpxR\|tr\|C4WZK6\|C4WZK6_KLEPN | 96.121 | 232 | 9 | 0 | 1 | 232 | 1 | 232 | 4.62e-155 | 425 | 100 | BAC0533\|cpxR\|tr\|C4WZK6\|C4WZK6_KLEPN |
| 5218_chromosome | cueR/ybbI | *Phytobacter ursingii* | Pu-PT4 | | IBAEHC_05054 | BAC0105\|cueR/ybbI\|sp\|P0A9G4\|CUER_EC | 85.075 | 134 | 20 | 0 | 1 | 134 | 1 | 134 | 9,91E-72 | 244 | 96 | BAC0105\|cueR/ybbI\|sp\|P0A9G4\|CUER_ECO |
| 5218_chromosome | cutE/lnt | *Phytobacter ursingii* | Pu-PT4 | | IBAEHC_04346 | BAC0115\|cutE/lnt\|sp\|P23930\|LNT_ECOLI | 83.953 | 511 | 82 | 0 | 1 | 511 | 1 | 511 | 0 | 886 | 99 | BAC0115\|cutE/lnt\|sp\|P23930\|LNT_ECOLI |
| 5218_chromosome | dsbA | *Phytobacter ursingii* | Pu-PT4 | | IBAEHC_00520 | BAC0136\|dsbA\|sp\|P0AEG4\|DSBA_ECOLI | 81.25 | 208 | 38 | 1 | 1 | 207 | 1 | 208 | 5.45e-131 | 362 | 100 | BAC0136\|dsbA\|sp\|P0AEG4\|DSBA_ECOLI |
| 5218_chromosome | dsbB | *Phytobacter ursingii* | Pu-PT4 | | IBAEHC_03653 | BAC0137\|dsbB\|sp\|P0A6M2\|DSBB_ECOLI | 81.818 | 176 | 32 | 0 | 1 | 176 | 1 | 176 | 2.84e-111 | 310 | 100 | BAC0137\|dsbB\|sp\|P0A6M2\|DSBB_ECOLI |
| 5218_chromosome | dsbC | *Phytobacter ursingii* | Pu-PT4 | | IBAEHC_01347 | BAC0138\|dsbC\|sp\|P0AEG6\|DSBC_ECOLI | 81.435 | 237 | 43 | 1 | 1 | 237 | 1 | 236 | 4,50E-134 | 413 | 100 | BAC0138\|dsbC\|sp\|P0AEG6\|DSBC_ECOLI |

| | | | | | | | | | | | | | | | | | | |
|---|---|---|---|---|---|---|---|---|---|---|---|---|---|---|---|---|---|---|
| 5218_chromosome | emmdR | *Phytobacter ursingii* | Pu-PT4 | | IBAEHC_02338 | BAC0146\|emmdR\|tr\|D5CJ69\|D5CJ69_ENTC | 89.542 | 459 | 48 | 0 | 1 | 459 | 1 | 459 | 0 | 825 | 99 | BAC0146\|emmdR\|tr\|D5CJ69\|D5CJ69_ENTCC |
| 5218_chromosome | emrA | *Phytobacter ursingii* | Pu-PT4 | | IBAEHC_01571 | BAC0147\|emrA\|sp\|P27303\|EMRA_ECOLI | 83.077 | 390 | 66 | 0 | 1 | 390 | 1 | 390 | 0 | 660 | 100 | BAC0147\|emrA\|sp\|P27303\|EMRA_ECOLI |
| 5218_chromosome | emrB | *Phytobacter ursingii* | Pu-PT4 | | IBAEHC_01570 | BAC0148\|emrB\|sp\|P0AEJ0\|EMRB_ECOLI | 93.426 | 502 | 33 | 0 | 1 | 502 | 1 | 502 | 0 | 937 | 98 | BAC0148\|emrB\|sp\|P0AEJ0\|EMRB_ECOLI |
| 5218_chromosome | emrD | *Phytobacter ursingii* | Pu-PT4 | | IBAEHC_00031 | BAC0149\|emrD\|sp\|P31442\|EMRD_ECOLI | 82.234 | 394 | 69 | 1 | 1 | 394 | 1 | 393 | 0 | 569 | 95 | BAC0149\|emrD\|sp\|P31442\|EMRD_ECOLI |
| 5218_chromosome | emrR | *Phytobacter ursingii* | Pu-PT4 | | IBAEHC_01572 | BAC0559\|emrR\|sp\|P0ACR9\|MPRA_ECOLI | 90.857 | 175 | 16 | 0 | 1 | 175 | 1 | 175 | 4.55e-121 | 334 | 99 | BAC0559\|emrR\|sp\|P0ACR9\|MPRA_ECOLI |
| 5218_chromosome | fabI | *Phytobacter ursingii* | Pu-PT4 | | IBAEHC_03180 | BAC0156\|fabI\|sp\|P0AEK4\|FABI_ECOLI | 93.893 | 262 | 16 | 0 | 1 | 262 | 1 | 262 | 0 | 510 | 100 | BAC0156\|fabI\|sp\|P0AEK4\|FABI_ECOLI |
| 5218_chromosome | fieF/yiip | *Phytobacter ursingii* | Pu-PT4 | | IBAEHC_00588 | BAC0167\|fieF/yiip\|sp\|P69380\|FIEF_ECOLI | 87.671 | 292 | 36 | 0 | 1 | 292 | 1 | 292 | 0 | 516 | 99 | BAC0167\|fieF/yiip\|sp\|P69380\|FIEF_ECOLI |
| 5218_chromosome | glpF | *Phytobacter ursingii* | Pu-PT4 | | IBAEHC_00601 | BAC0181\|glpF\|sp\|P0AER0\|GLPF_ECOLI | 89.362 | 282 | 29 | 1 | 1 | 282 | 1 | 281 | 0 | 515 | 100 | BAC0181\|glpF\|sp\|P0AER0\|GLPF_ECOLI |
| 5218_chromosome | glpF | *Phytobacter ursingii* | Pu-PT4 | | IBAEHC_01200 | BAC0181\|glpF\|sp\|P0AER0\|GLPF_ECOLI | 92.308 | 78 | 6 | 0 | 1 | 78 | 1 | 78 | 2,22E-31 | 147 | 96 | BAC0181\|glpF\|sp\|P0AER0\|GLPF_ECOLI |
| 5218_chromosome | ibpA | *Phytobacter ursingii* | Pu-PT4 | | IBAEHC_00018 | BAC0194\|ibpA\|sp\|P0C054\|IBPA_ECOLI | 94.161 | 137 | 8 | 0 | 1 | 137 | 1 | 137 | 1.9e-95 | 266 | 100 | BAC0194\|ibpA\|sp\|P0C054\|IBPA_ECOLI |
| 5218_chromosome | ibpB | *Phytobacter ursingii* | Pu-PT4 | | IBAEHC_00019 | BAC0195\|ibpB\|sp\|P0C058\|IBPB_ECOLI | 80.986 | 142 | 27 | 0 | 1 | 142 | 1 | 142 | 5,01E-70 | 243 | 100 | BAC0195\|ibpB\|sp\|P0C058\|IBPB_ECOLI |
| 5218_chromosome | iclR | *Phytobacter ursingii* | Pu-PT4 | | IBAEHC_05542 | BAC0196\|iclR\|sp\|P16528\|ICLR_ECOLI | 87.226 | 274 | 35 | 0 | 1 | 274 | 1 | 274 | 0 | 495 | 99 | BAC0196\|iclR\|sp\|P16528\|ICLR_ECOLI |
| 5218_chromosome | kexD | *Phytobacter ursingii* | Pu-PT4 | | IBAEHC_02862 | BAC0492\|kexD\|tr\|A6TA71\|A6TA71_KLEP7 | 86.307 | 1037 | 142 | 0 | 1 | 1037 | 1 | 1037 | 0 | 1838 | 99 | BAC0492\|kexD\|tr\|A6TA71\|A6TA71_KLEP7 |
| 5218_chromosome | kpnE | *Phytobacter ursingii* | Pu-PT4 | | IBAEHC_02985 | BAC0476\|kpnE\|tr\|C4X7Z3\|C4X7Z3_KLEPN | 80 | 120 | 24 | 0 | 1 | 120 | 1 | 120 | 4.06e-64 | 186 | 100 | BAC0476\|kpnE\|tr\|C4X7Z3\|C4X7Z3_KLEPN |
| 5218_chromosome | kpnF | *Phytobacter ursingii* | Pu-PT4 | | IBAEHC_02986 | BAC0477\|kpnF\|tr\|C4X7Z4\|C4X7Z4_KLEPN | 82.569 | 109 | 19 | 0 | 1 | 109 | 1 | 109 | 3.55e-61 | 177 | 100 | BAC0477\|kpnF\|tr\|C4X7Z4\|C4X7Z4_KLEPN |
| 5218_chromosome | kpnO | *Phytobacter ursingii* | Pu-PT4 | | IBAEHC_02008 | BAC0529\|kpnO\|tr\|C4XBC3\|C4XBC3_KLEPN | 81.067 | 375 | 59 | 3 | 1 | 373 | 1 | 365 | 0 | 602 | 100 | BAC0529\|kpnO\|tr\|C4XBC3\|C4XBC3_KLEPN |
| 5218_chromosome | marA | *Phytobacter ursingii* | Pu-PT4 | | IBAEHC_03067 | BAC0560\|marA\|sp\|P0ACH5\|MARA_ECOLI | 92.126 | 127 | 10 | 0 | 1 | 127 | 1 | 127 | 2,63E-71 | 245 | 100 | BAC0560\|marA\|sp\|P0ACH5\|MARA_ECOLI |
| 5218_chromosome | marR | *Phytobacter ursingii* | Pu-PT4 | | IBAEHC_03068 | BAC0561\|marR\|sp\|P27245\|MARR_ECOLI | 87.5 | 144 | 18 | 0 | 11 | 154 | 1 | 144 | 5,68E-79 | 266 | 94 | BAC0561\|marR\|sp\|P27245\|MARR_ECOLI |
| 5218_chromosome | mdfA/cmr | *Phytobacter ursingii* | Pu-PT4 | | IBAEHC_04155 | BAC0208\|mdfA/cmr\|sp\|P0AEY8\|MDFA_ECO | 86.308 | 409 | 56 | 0 | 1 | 409 | 1 | 409 | 0 | 713 | 99 | BAC0208\|mdfA/cmr\|sp\|P0AEY8\|MDFA_ECOL |
| 5218_chromosome | mdtB/yegN | *Phytobacter ursingii* | Pu-PT4 | | IBAEHC_02119 | BAC0211\|mdtB/yegN\|sp\|P76398\|MDTB_ECO | 89.904 | 1040 | 105 | 0 | 1 | 1040 | 1 | 1040 | 0 | 1832 | 100 | BAC0211\|mdtB/yegN\|sp\|P76398\|MDTB_ECOL |
| 5218_chromosome | mdtC/yegO | *Phytobacter ursingii* | Pu-PT4 | | IBAEHC_02118 | BAC0212\|mdtC/yegO\|sp\|P76399\|MDTC_ECO | 89.951 | 1025 | 103 | 0 | 1 | 1025 | 1 | 1025 | 0 | 1828 | 100 | BAC0212\|mdtC/yegO\|sp\|P76399\|MDTC_ECO |
| 5218_chromosome | mdtG/yceE | *Phytobacter ursingii* | Pu-PT4 | | IBAEHC_02471 | BAC0215\|mdtG/yceE\|sp\|P25744\|MDTG_ECO | 84.328 | 402 | 60 | 1 | 2 | 403 | 5 | 403 | 0 | 660 | 98 | BAC0215\|mdtG/yceE\|sp\|P25744\|MDTG_ECO |
| 5218_chromosome | mdtK/ydhE | *Phytobacter ursingii* | Pu-PT4 | | IBAEHC_02764 | BAC0218\|mdtK/ydhE\|sp\|P37340\|MDTK_ECO | 88.84 | 457 | 51 | 0 | 1 | 457 | 1 | 457 | 0 | 810 | 100 | BAC0218\|mdtK/ydhE\|sp\|P37340\|MDTK_ECOL |
| 5218_chromosome | mgtA | *Phytobacter ursingii* | Pu-PT4 | | IBAEHC_05302 | BAC0087\|mgtA\|sp\|P0ABB8\|ATMA_ECOLI | 85.683 | 901 | 126 | 1 | 1 | 901 | 1 | 898 | 0 | 1607 | 100 | BAC0087\|mgtA\|sp\|P0ABB8\|ATMA_ECOLI |
| 5218_chromosome | mntH/yfeP | *Phytobacter ursingii* | Pu-PT4 | | IBAEHC_01859 | BAC0251\|mntH/yfeP\|sp\|P0A769\|MNTH_ECO | 89.563 | 412 | 43 | 0 | 1 | 412 | 1 | 412 | 0 | 728 | 100 | BAC0251\|mntH/yfeP\|sp\|P0A769\|MNTH_ECOL |
| 5218_chromosome | mntP/yebN | *Phytobacter ursingii* | Pu-PT4 | | IBAEHC_03755 | BAC0252\|mntP/yebN\|sp\|P76264\|MNTP_ECO | 84.409 | 186 | 29 | 0 | 1 | 186 | 1 | 186 | 3,61E-100 | 323 | 99 | BAC0252\|mntP/yebN\|sp\|P76264\|MNTP_ECO |
| 5218_chromosome | mntR | *Phytobacter ursingii* | Pu-PT4 | | IBAEHC_04201 | BAC0253\|mntR\|sp\|P0A9F1\|MNTR_ECOLI | 88.235 | 153 | 17 | 1 | 1 | 152 | 1 | 153 | 2.04e-93 | 263 | 97 | BAC0253\|mntR\|sp\|P0A9F1\|MNTR_ECOLI |
| 5218_chromosome | modA | *Phytobacter ursingii* | Pu-PT4 | | IBAEHC_04258 | BAC0609\|modA\|sp\|P37329\|MODA_ECOLI | 84.314 | 255 | 40 | 0 | 1 | 255 | 1 | 255 | 2,11E-145 | 443 | 99 | BAC0609\|modA\|sp\|P37329\|MODA_ECOLI |
| 5218_chromosome | modB | *Phytobacter ursingii* | Pu-PT4 | | IBAEHC_04257 | BAC0610\|modB\|sp\|P0AF01\|MODB_ECOLI | 92.576 | 229 | 17 | 0 | 1 | 229 | 1 | 229 | 1,09E-125 | 391 | 100 | BAC0610\|modB\|sp\|P0AF01\|MODB_ECOLI |
| 5218_chromosome | modC | *Phytobacter ursingii* | Pu-PT4 | | IBAEHC_04256 | BAC0611\|modC\|sp\|P09833\|MODC_ECOLI | 86.648 | 352 | 47 | 0 | 1 | 352 | 1 | 352 | 0 | 590 | 100 | BAC0611\|modC\|sp\|P09833\|MODC_ECOLI |
| 5218_chromosome | ncrA | *Phytobacter ursingii* | Pu-PT4 | | IBAEHC_01069 | BAC0698\|ncrA\|tr\|Q1KLR2\|Q1KLR2_SERMA | 82.407 | 432 | 76 | 0 | 1 | 432 | 1 | 432 | 0 | 718 | 100 | BAC0698\|ncrA\|tr\|Q1KLR2\|Q1KLR2_SERMA |
| 5218_chromosome | ncrC | *Phytobacter ursingii* | Pu-PT4 | | IBAEHC_01071 | BAC0265\|ncrC\|tr\|D5CKG5\|D5CKG5_ENTCC | 86.649 | 382 | 43 | 2 | 1 | 382 | 1 | 374 | 0 | 683 | 99 | BAC0265\|ncrC\|tr\|D5CKG5\|D5CKG5_ENTCC |
| 5218_chromosome | nfsA | *Phytobacter ursingii* | Pu-PT4 | | IBAEHC_04142 | BAC0540\|nfsA\|sp\|P17117\|NFSA_ECOLI | 82.083 | 240 | 43 | 0 | 1 | 240 | 1 | 240 | 1,55E-129 | 402 | 100 | BAC0540\|nfsA\|sp\|P17117\|NFSA_ECOLI |
| 5218_chromosome | nikA | *Phytobacter ursingii* | Pu-PT4 | | IBAEHC_00331 | BAC0270\|nikA\|sp\|P33590\|NIKA_ECOLI | 81.071 | 523 | 99 | 0 | 1 | 523 | 2 | 524 | 0 | 896 | 100 | BAC0270\|nikA\|sp\|P33590\|NIKA_ECOLI |
| 5218_chromosome | nikB | *Phytobacter ursingii* | Pu-PT4 | | IBAEHC_00330 | BAC0271\|nikB\|sp\|P33591\|NIKB_ECOLI | 83.758 | 314 | 51 | 0 | 1 | 314 | 1 | 314 | 0 | 548 | 100 | BAC0271\|nikB\|sp\|P33591\|NIKB_ECOLI |
| 5218_chromosome | nikC | *Phytobacter ursingii* | Pu-PT4 | | IBAEHC_00329 | BAC0272\|nikC\|sp\|P0AFA9\|NIKC_ECOLI | 84.477 | 277 | 43 | 0 | 1 | 277 | 1 | 277 | 2,11E-146 | 447 | 100 | BAC0272\|nikC\|sp\|P0AFA9\|NIKC_ECOLI |
| 5218_chromosome | nikR | *Phytobacter ursingii* | Pu-PT4 | | IBAEHC_00326 | BAC0275\|nikR\|sp\|P0A6Z6\|NIKR_ECOLI | 85.606 | 132 | 19 | 0 | 1 | 132 | 1 | 132 | 6.87e-72 | 207 | 89 | BAC0275\|nikR\|sp\|P0A6Z6\|NIKR_ECOLI |
| 5218_chromosome | nirB | *Phytobacter ursingii* | Pu-PT4 | | IBAEHC_01070 | BAC0277\|nirB\|tr\|Q6RUG2\|Q6RUG2_KLEOX | 85.393 | 89 | 13 | 0 | 1 | 89 | 1 | 89 | 6,43E-39 | 158 | 100 | BAC0277\|nirB\|tr\|Q6RUG2\|Q6RUG2_KLEOX |
| 5218_chromosome | ostA/lptD | *Phytobacter ursingii* | Pu-PT4 | | IBAEHC_04606 | BAC0296\|ostA/lptD\|sp\|P31554\|LPTD_ECOLI | 82.015 | 784 | 137 | 3 | 9 | 788 | 1 | 784 | 0 | 1363 | 99 | BAC0296\|ostA/lptD\|sp\|P31554\|LPTD_ECOLI |
| 5218_chromosome | oxyRkp | *Phytobacter ursingii* | Pu-PT4 | | IBAEHC_00632 | BAC0536\|oxyRkp\|tr\|C4WZN6\|C4WZN6_KLE | 97.705 | 305 | 7 | 0 | 1 | 305 | 1 | 305 | 0 | 611 | 100 | BAC0536\|oxyRkp\|tr\|C4WZN6\|C4WZN6_KLEP |
| 5218_chromosome | phoB | *Phytobacter ursingii* | Pu-PT4 | | IBAEHC_02608 | BAC0530\|phoB\|tr\|C4X6T6\|C4X6T6_KLEPN | 90.541 | 222 | 21 | 0 | 1 | 222 | 15 | 236 | 3,08E-135 | 415 | 99 | BAC0530\|phoB\|tr\|C4X6T6\|C4X6T6_KLEPN |
| 5218_chromosome | phoR | *Phytobacter ursingii* | Pu-PT4 | | IBAEHC_02607 | BAC0531\|phoR\|tr\|C4X6T5\|C4X6T5_KLEPN | 80.962 | 478 | 90 | 1 | 1 | 477 | 5 | 482 | 0 | 821 | 99 | BAC0531\|phoR\|tr\|C4X6T5\|C4X6T5_KLEPN |
| 5218_chromosome | pitA | *Phytobacter ursingii* | Pu-PT4 | | IBAEHC_00297 | BAC0312\|pitA\|sp\|P0AFJ7\|PITA_ECOLI | 85.772 | 499 | 70 | 1 | 1 | 498 | 1 | 499 | 0 | 848 | 100 | BAC0312\|pitA\|sp\|P0AFJ7\|PITA_ECOLI |
| 5218_chromosome | pstA | *Phytobacter ursingii* | Pu-PT4 | | IBAEHC_05586 | BAC0315\|pstA\|sp\|P07654\|PSTA_ECOLI | 91.186 | 295 | 26 | 0 | 1 | 295 | 1 | 295 | 0 | 541 | 100 | BAC0315\|pstA\|sp\|P07654\|PSTA_ECOLI |
| 5218_chromosome | pstB | *Phytobacter ursingii* | Pu-PT4 | | IBAEHC_05587 | BAC0316\|pstB\|sp\|P0AAH0\|PSTB_ECOLI | 97.276 | 257 | 7 | 0 | 1 | 257 | 1 | 257 | 0 | 526 | 100 | BAC0316\|pstB\|sp\|P0AAH0\|PSTB_ECOLI |
| 5218_chromosome | pstC | *Phytobacter ursingii* | Pu-PT4 | | IBAEHC_05585 | BAC0317\|pstC\|sp\|P0AGH8\|PSTC_ECOLI | 94.671 | 319 | 17 | 0 | 1 | 319 | 1 | 319 | 0 | 593 | 100 | BAC0317\|pstC\|sp\|P0AGH8\|PSTC_ECOLI |
| 5218_chromosome | pstS | *Phytobacter ursingii* | Pu-PT4 | | IBAEHC_05584 | BAC0318\|pstS\|sp\|P0AG82\|PSTS_ECOLI | 87.861 | 346 | 42 | 0 | 1 | 346 | 1 | 346 | 0 | 602 | 100 | BAC0318\|pstS\|sp\|P0AG82\|PSTS_ECOLI |
| 5218_chromosome | rcnR/yohL | *Phytobacter ursingii* | Pu-PT4 | | IBAEHC_01702 | BAC0332\|rcnR/yohL\|sp\|P64530\|RCNR_ECO | 87.778 | 90 | 11 | 0 | 1 | 90 | 1 | 90 | 2,35E-39 | 161 | 100 | BAC0332\|rcnR/yohL\|sp\|P64530\|RCNR_ECOL |
| 5218_chromosome | robA | *Phytobacter ursingii* | Pu-PT4 | | IBAEHC_04543 | BAC0334\|robA\|sp\|P0ACI0\|ROB_ECOLI | 82.007 | 289 | 52 | 0 | 1 | 289 | 1 | 289 | 0 | 498 | 100 | BAC0334\|robA\|sp\|P0ACI0\|ROB_ECOLI |
| 5218_chromosome | rpoS | *Phytobacter ursingii* | Pu-PT4 | | IBAEHC_01487 | BAC0335\|rpoS\|sp\|P35540\|RPOS_SHIFL | 98.788 | 330 | 4 | 0 | 1 | 330 | 1 | 330 | 0 | 652 | 100 | BAC0335\|rpoS\|sp\|P35540\|RPOS_SHIFL |
| 5218_chromosome | smdA | *Phytobacter ursingii* | Pu-PT4 | | IBAEHC_04997 | BAC0353\|smdA\|tr\|A7VN01\|A7VN01_SERMA | 81.431 | 587 | 109 | 0 | 1 | 587 | 1 | 587 | 0 | 954 | 100 | BAC0353\|smdA\|tr\|A7VN01\|A7VN01_SERMA |
| 5218_chromosome | sodA | *Phytobacter ursingii* | Pu-PT4 | | IBAEHC_00581 | BAC0368\|sodA\|sp\|P00448\|SODM_ECOLI | 97.087 | 206 | 6 | 0 | 1 | 206 | 1 | 206 | 1,32E-136 | 417 | 100 | BAC0368\|sodA\|sp\|P00448\|SODM_ECOLI |
| 5218_chromosome | sodB | *Phytobacter ursingii* | Pu-PT4 | | IBAEHC_02776 | BAC0707\|sodB\|sp\|P0AGD3\|SODF_ECOLI | 90.674 | 193 | 18 | 0 | 1 | 193 | 1 | 193 | 4.61e-133 | 366 | 100 | BAC0707\|sodB\|sp\|P0AGD3\|SODF_ECOLI |
| 5218_chromosome | soxR | *Phytobacter ursingii* | Pu-PT4 | | IBAEHC_05474 | BAC0370\|soxR\|sp\|P0ACS2\|SOXR_ECOLI | 90.132 | 152 | 15 | 0 | 1 | 152 | 1 | 152 | 3.24e-102 | 285 | 100 | BAC0370\|soxR\|sp\|P0ACS2\|SOXR_ECOLI |
| 5218_chromosome | soxS | *Phytobacter ursingii* | Pu-PT4 | | IBAEHC_05475 | BAC0371\|soxS\|sp\|P0A9E2\|SOXS_ECOLI | 90.476 | 105 | 10 | 0 | 1 | 105 | 1 | 105 | 4.9e-69 | 197 | 98 | BAC0371\|soxS\|sp\|P0A9E2\|SOXS_ECOLI |
| 5218_chromosome | sugE | *Phytobacter ursingii* | Pu-PT4 | | IBAEHC_05417 | BAC0378\|sugE\|sp\|P69937\|SUGE_ECOLI | 87.5 | 104 | 13 | 0 | 1 | 104 | 1 | 104 | 2.53e-59 | 172 | 99 | BAC0378\|sugE\|sp\|P69937\|SUGE_ECOLI |
| 5218_chromosome | tolC | *Phytobacter ursingii* | Pu-PT4 | | IBAEHC_01118 | BAC0393\|tolC\|sp\|P02930\|TOLC_ECOLI | 86.777 | 484 | 60 | 2 | 1 | 480 | 1 | 484 | 0 | 823 | 99 | BAC0393\|tolC\|sp\|P02930\|TOLC_ECOLI |
| 5218_chromosome | ychH | *Phytobacter ursingii* | Pu-PT4 | | IBAEHC_03502 | BAC0434\|ychH\|sp\|P0AB49\|YCHH_ECOLI | 86.957 | 92 | 11 | 1 | 1 | 91 | 1 | 92 | 1,89E-30 | 139 | 100 | BAC0434\|ychH\|sp\|P0AB49\|YCHH_ECOLI |
| 5218_chromosome | yieF | *Phytobacter ursingii* | Pu-PT4 | | IBAEHC_05593 | BAC0541\|yieF\|sp\|P0AGE6\|YIEF_ECOLI | 83.422 | 187 | 31 | 0 | 1 | 187 | 1 | 187 | 8,88E-103 | 327 | 99 | BAC0541\|yieF\|sp\|P0AGE6\|YIEF_ECOLI |
| 5218_chromosome | zntR/yhdM | *Phytobacter ursingii* | Pu-PT4 | | IBAEHC_00785 | BAC0462\|zntR/yhdM\|sp\|P0ACS5\|ZNTR_ECO | 86.429 | 140 | 19 | 0 | 1 | 140 | 1 | 140 | 8.27e-91 | 255 | 99 | BAC0462\|zntR/yhdM\|sp\|P0ACS5\|ZNTR_ECO |
| 5218_chromosome | znuB/yebI | *Phytobacter ursingii* | Pu-PT4 | | IBAEHC_03799 | BAC0464\|znuB/yebI\|sp\|P39832\|ZNUB_ECOL | 92.337 | 261 | 20 | 0 | 1 | 261 | 1 | 261 | 7,69E-158 | 475 | 100 | BAC0464\|znuB/yebI\|sp\|P39832\|ZNUB_ECOLI |
| 5218_chromosome | znuC/yebM | *Phytobacter ursingii* | Pu-PT4 | | IBAEHC_03798 | BAC0465\|znuC/yebM\|sp\|P0A9X1\|ZNUC_EC | 88 | 250 | 30 | 0 | 1 | 250 | 1 | 250 | 6,78E-149 | 449 | 99 | BAC0465\|znuC/yebM\|sp\|P0A9X1\|ZNUC_ECO |
| 5218_chromosome | zraR/hydH | *Phytobacter ursingii* | Pu-PT4 | | IBAEHC_00508 | BAC0467\|zraR/hydH\|sp\|P14375\|ZRAR_ECO | 82.432 | 444 | 74 | 2 | 1 | 443 | 1 | 441 | 0 | 736 | 100 | BAC0467\|zraR/hydH\|sp\|P14375\|ZRAR_ECOL |
| 5218_chromosome | zupT/ygiE | *Phytobacter ursingii* | Pu-PT4 | | IBAEHC_01114 | BAC0469\|zupT/ygiE\|sp\|P0A8H3\|ZUPT_ECO | 88.803 | 259 | 27 | 1 | 1 | 259 | 1 | 257 | 1,59E-140 | 431 | 100 | BAC0469\|zupT/ygiE\|sp\|P0A8H3\|ZUPT_ECOL |
| 5218_chromosome | zur/yjbK | *Phytobacter ursingii* | Pu-PT4 | | IBAEHC_05492 | BAC0470\|zur/yjbK\|sp\|P0AC51\|ZUR_ECOLI | 88.304 | 171 | 20 | 0 | 1 | 171 | 1 | 171 | 1.9e-114 | 317 | 100 | BAC0470\|zur/yjbK\|sp\|P0AC51\|ZUR_ECOLI |
| 5218_plasmid | arsA | *Phytobacter ursingii* | Pu-PT4 | 4 | LFCMMG_0218 | BAC0030\|arsA\|sp\|P52145\|ARSA2_ECOLX | 99.142 | 583 | 5 | 0 | 1 | 583 | 1 | 583 | 0 | 1181 | 100 | BAC0030\|arsA\|sp\|P52145\|ARSA2_ECOLX |
| 5218_plasmid | arsB | *Phytobacter ursingii* | Pu-PT4 | 4 | LFCMMG_0219 | BAC0576\|arsB\|sp\|P52146\|ARSB2_ECOLX | 99.534 | 429 | 2 | 0 | 1 | 429 | 1 | 429 | 0 | 822 | 100 | BAC0576\|arsB\|sp\|P52146\|ARSB2_ECOLX |
| 5218_plasmid | arsC | *Phytobacter ursingii* | Pu-PT4 | 4 | LFCMMG_0220 | BAC0583\|arsC\|sp\|P52147\|ARSC2_ECOLX | 99.291 | 141 | 1 | 0 | 1 | 141 | 1 | 141 | 1.43e-102 | 285 | 100 | BAC0583\|arsC\|sp\|P52147\|ARSC2_ECOLX |
| 5218_plasmid | arsD | *Phytobacter ursingii* | Pu-PT4 | 4 | LFCMMG_0217 | BAC0587\|arsD\|sp\|P52148\|ARSD2_ECOLX | 98.333 | 120 | 2 | 0 | 1 | 120 | 1 | 120 | 1,76E-71 | 245 | 100 | BAC0587\|arsD\|sp\|P52148\|ARSD2_ECOLX |
| 5218_plasmid | arsR | *Phytobacter ursingii* | Pu-PT4 | 4 | LFCMMG_0216 | BAC0591\|arsR\|sp\|P52144\|ARSR2_ECOLX | 100 | 117 | 0 | 0 | 1 | 117 | 1 | 117 | 2.09e-84 | 237 | 100 | BAC0591\|arsR\|sp\|P52144\|ARSR2_ECOLX |
| 5218_plasmid | merA | *Phytobacter ursingii* | Pu-PT4 | 4 | LFCMMG_0136 | sp\|P94702\|MERA_ENTAG | 99.643 | 561 | 2 | 0 | 1 | 561 | 1 | 561 | 0 | 1133 | 100 | sp\|P94702\|MERA_ENTAG |
| 5218_plasmid | merC | *Phytobacter ursingii* | Pu-PT4 | 4 | LFCMMG_0137 | BAC0664\|merC\|tr\|O66048\|O66048_PSEST | 80.142 | 141 | 28 | 0 | 1 | 141 | 1 | 141 | 2,01E-63 | 226 | 100 | BAC0664\|merC\|tr\|O66048\|O66048_PSEST |
| 5218_plasmid | merD | *Phytobacter ursingii* | Pu-PT4 | 4 | LFCMMG_0135 | sp\|P0A2Q7\|MERD_ENTAG | 100 | 121 | 0 | 0 | 1 | 121 | 1 | 121 | 1.72e-83 | 235 | 100 | sp\|P0A2Q7\|MERD_ENTAG |
| 5218_plasmid | merE | *Phytobacter ursingii* | Pu-PT4 | 4 | LFCMMG_0134 | BAC0672\|merE\|tr\|Q79BE4\|Q79BE4_PSEST | 96.154 | 78 | 3 | 0 | 1 | 78 | 1 | 78 | 2,00E-51 | 150 | 100 | BAC0672\|merE\|tr\|Q79BE4\|Q79BE4_PSEST |
| 5218_plasmid | merP | *Phytobacter ursingii* | Pu-PT4 | 4 | LFCMMG_0138 | sp\|P0A218\|MERP_ENTCL | 100 | 91 | 0 | 0 | 1 | 91 | 1 | 91 | 9,90E-49 | 182 | 100 | sp\|P0A218\|MERP_ENTCL |
| 5218_plasmid | merR | *Phytobacter ursingii* | Pu-PT4 | 4 | LFCMMG_0140 | BAC0689\|merR\|tr\|Q934S8\|Q934S8_THIFE | 88.742 | 151 | 17 | 0 | 1 | 151 | 1 | 151 | 1.76e-98 | 275 | 100 | BAC0689\|merR\|tr\|Q934S8\|Q934S8_THIFE |
| 5218_plasmid | merT | *Phytobacter ursingii* | Pu-PT4 | 4 | LFCMMG_0139 | sp\|P94700\|MERT_ENTAG | 100 | 120 | 0 | 0 | 2 | 121 | 7 | 126 | 2.75e-84 | 237 | 99 | sp\|P94700\|MERT_ENTAG |
| 5218_plasmid | pcoA | *Phytobacter ursingii* | Pu-PT4 | 4 | LFCMMG_0076 | BAC0303\|pcoA\|sp\|Q47452\|PCOA_ECOLX | 100 | 605 | 0 | 0 | 1 | 605 | 1 | 605 | 0 | 1255 | 100 | BAC0303\|pcoA\|sp\|Q47452\|PCOA_ECOLX |
| 5218_plasmid | pcoB | *Phytobacter ursingii* | Pu-PT4 | 4 | LFCMMG_0077 | BAC0304\|pcoB\|sp\|Q47453\|PCOB_ECOLX | 99.662 | 296 | 1 | 0 | 3 | 298 | 1 | 296 | 0 | 608 | 99 | BAC0304\|pcoB\|sp\|Q47453\|PCOB_ECOLX |
| 5218_plasmid | pcoC | *Phytobacter ursingii* | Pu-PT4 | 4 | LFCMMG_0078 | BAC0305\|pcoC\|sp\|Q47454\|PCOC_ECOLX | 100 | 126 | 0 | 0 | 1 | 126 | 1 | 126 | 1,04E-75 | 256 | 100 | BAC0305\|pcoC\|sp\|Q47454\|PCOC_ECOLX |
| 5218_plasmid | pcoD | *Phytobacter ursingii* | Pu-PT4 | 4 | LFCMMG_0079 | BAC0306\|pcoD\|sp\|Q47455\|PCOD_ECOLX | 100 | 309 | 0 | 0 | 1 | 309 | 1 | 309 | 0 | 612 | 100 | BAC0306\|pcoD\|sp\|Q47455\|PCOD_ECOLX |
| 5218_plasmid | pcoE | *Phytobacter ursingii* | Pu-PT4 | 4 | LFCMMG_0082 | BAC0307\|pcoE\|sp\|Q47459\|PCOE_ECOLX | 90.972 | 144 | 13 | 0 | 1 | 144 | 1 | 144 | 1.94e-83 | 237 | 100 | BAC0307\|pcoE\|sp\|Q47459\|PCOE_ECOLX |
| 5218_plasmid | pcoR | *Phytobacter ursingii* | Pu-PT4 | 4 | LFCMMG_0080 | BAC0308\|pcoR\|sp\|Q47456\|PCOR_ECOLX | 100 | 226 | 0 | 0 | 1 | 226 | 1 | 226 | 6,75E-153 | 457 | 100 | BAC0308\|pcoR\|sp\|Q47456\|PCOR_ECOLX |
| 5218_plasmid | pcoS | *Phytobacter ursingii* | Pu-PT4 | 4 | LFCMMG_0081 | BAC0309\|pcoS\|sp\|Q47457\|PCOS_ECOLX | 98.712 | 466 | 6 | 0 | 1 | 466 | 1 | 466 | 0 | 945 | 100 | BAC0309\|pcoS\|sp\|Q47457\|PCOS_ECOLX |
| 5218_plasmid | qacEdelta1 | *Phytobacter ursingii* | Pu-PT4 | 4 | LFCMMG_0158 | BAC0323\|qacEdelta1\|tr\|Q7BQY4\|Q7BQY4_P | 100 | 115 | 0 | 0 | 1 | 115 | 1 | 115 | 2,07E-61 | 219 | 100 | BAC0323\|qacEdelta1\|tr\|Q7BQY4\|Q7BQY4_PS |
| 5218_plasmid | silA | *Phytobacter ursingii* | Pu-PT4 | 4 | LFCMMG_0069 | BAC0341\|silA\|sp\|Q9ZHC9\|SILA_SALTM | 99.141 | 1048 | 9 | 0 | 1 | 1048 | 1 | 1048 | 0 | 2103 | 100 | BAC0341\|silA\|sp\|Q9ZHC9\|SILA_SALTM |
| 5218_plasmid | silB | *Phytobacter ursingii* | Pu-PT4 | 4 | LFCMMG_0068 | BAC0342\|silB\|sp\|Q9ZHD0\|SILB_SALTM | 96.047 | 430 | 17 | 0 | 1 | 430 | 1 | 430 | 0 | 857 | 100 | BAC0342\|silB\|sp\|Q9ZHD0\|SILB_SALTM |
| 5218_plasmid | silC | *Phytobacter ursingii* | Pu-PT4 | 4 | LFCMMG_0066 | BAC0343\|silC\|sp\|Q9ZHD2\|SILC_SALTM | 96.746 | 461 | 15 | 0 | 1 | 461 | 1 | 461 | 0 | 908 | 100 | BAC0343\|silC\|sp\|Q9ZHD2\|SILC_SALTM |
| 5218_plasmid | silE | *Phytobacter ursingii* | Pu-PT4 | 4 | LFCMMG_0063 | BAC0344\|silE\|sp\|Q9Z4N3\|SILE_SALTM | 86.014 | 143 | 20 | 0 | 1 | 143 | 1 | 143 | 3,92E-72 | 248 | 100 | BAC0344\|silE\|sp\|Q9Z4N3\|SILE_SALTM |
| 5218_plasmid | silF | *Phytobacter ursingii* | Pu-PT4 | 4 | LFCMMG_0067 | tr\|R4WBT7\|R4WBT7_KLEPN | 97.436 | 117 | 3 | 0 | 1 | 117 | 1 | 117 | 1.37e-82 | 232 | 100 | tr\|R4WBT7\|R4WBT7_KLEPN |
| 5218_plasmid | silP | *Phytobacter ursingii* | Pu-PT4 | 4 | LFCMMG_0071 | BAC0346\|silP\|sp\|Q9ZHC7\|SILP_SALTM | 98.403 | 814 | 12 | 1 | 1 | 813 | 11 | 824 | 0 | 1629 | 100 | BAC0346\|silP\|sp\|Q9ZHC7\|SILP_SALTM |

| | | | | | | | | | | | | | | | | | | |
|---|---|---|---|---|---|---|---|---|---|---|---|---|---|---|---|---|---|---|
| 5218_plasmid | silR | *Phytobacter ursingii* | Pu-PT4 | 4 | LFCMMG_0065 | BAC0347\|silR\|sp\|Q9ZHD3\|SILR_SALTM | 92.982 | 228 | 14 | 2 | 1 | 226 | 1 | 228 | 1,07E-136 | 419 | 100 | BAC0347\|silR\|sp\|Q9ZHD3\|SILR_SALTM |
| 5218_plasmid | silS | *Phytobacter ursingii* | Pu-PT4 | 4 | LFCMMG_0064 | BAC0348\|silS\|sp\|Q9ZHD4\|SILS_SALTM | 91.498 | 494 | 38 | 3 | 1 | 490 | 1 | 494 | 0 | 907 | 99 | BAC0348\|silS\|sp\|Q9ZHD4\|SILS_SALTM |
| 522_chromosome | acrA | *Phytobacter diazotrophicus* | Pd-PT1 | | NHFOKC_04421 | BAC0005\|acrA\|sp\|P0AE06\|ACRA_ECOLI | 84.171 | 398 | 62 | 1 | 1 | 398 | 1 | 397 | 0 | 642 | 100 | BAC0005\|acrA\|sp\|P0AE06\|ACRA_ECOLI |
| 522_chromosome | acrB | *Phytobacter diazotrophicus* | Pd-PT1 | | NHFOKC_04422 | BAC0006\|acrB\|sp\|P31224\|ACRB_ECOLI | 89.228 | 1049 | 113 | 0 | 1 | 1049 | 1 | 1049 | 0 | 1907 | 100 | BAC0006\|acrB\|sp\|P31224\|ACRB_ECOLI |
| 522_chromosome | acrD | *Phytobacter diazotrophicus* | Pd-PT1 | | NHFOKC_01453 | BAC0563\|acrD\|tr\|Q8ZN77\|Q8ZN77_SALTY | 90.725 | 1035 | 96 | 0 | 1 | 1035 | 1 | 1035 | 0 | 1945 | 99 | BAC0563\|acrD\|tr\|Q8ZN77\|Q8ZN77_SALTY |
| 522_chromosome | actP/yjcG | *Phytobacter diazotrophicus* | Pd-PT1 | | NHFOKC_05277 | BAC0564\|actP/yjcG\|sp\|P32705\|ACTP_ECOL | 90.71 | 549 | 51 | 0 | 1 | 549 | 1 | 549 | 0 | 1009 | 100 | BAC0564\|actP/yjcG\|sp\|P32705\|ACTP_ECOLI |
| 522_chromosome | arsB | *Phytobacter diazotrophicus* | Pd-PT1 | | NHFOKC_03021 | BAC0577\|arsB\|sp\|P74985\|ARSB_YEREN | 90.443 | 429 | 41 | 0 | 1 | 429 | 1 | 429 | 0 | 769 | 100 | BAC0577\|arsB\|sp\|P74985\|ARSB_YEREN |
| 522_chromosome | arsC | *Phytobacter diazotrophicus* | Pd-PT1 | | NHFOKC_02513 | BAC0584\|arsC\|sp\|O50595\|ARSC_ACIMA | 92.199 | 141 | 11 | 0 | 1 | 141 | 1 | 141 | 3,26E-80 | 269 | 100 | BAC0584\|arsC\|sp\|O50595\|ARSC_ACIMA |
| 522_chromosome | arsC | *Phytobacter diazotrophicus* | Pd-PT1 | | NHFOKC_03022 | BAC0584\|arsC\|sp\|O50595\|ARSC_ACIMA | 83.688 | 141 | 23 | 0 | 1 | 141 | 1 | 141 | 3,01E-75 | 256 | 100 | BAC0584\|arsC\|sp\|O50595\|ARSC_ACIMA |
| 522_chromosome | arsH | *Phytobacter diazotrophicus* | Pd-PT1 | | NHFOKC_03019 | BAC0034\|arsH\|tr\|E8PS81\|E8PS81_YERPE | 92.241 | 232 | 18 | 0 | 1 | 232 | 1 | 232 | 7,10E-150 | 450 | 100 | BAC0034\|arsH\|tr\|E8PS81\|E8PS81_YERPE |
| 522_chromosome | arsR | *Phytobacter diazotrophicus* | Pd-PT1 | | NHFOKC_03020 | BAC0588\|arsR\|tr\|P74986\|P74986_YEREN | 82.178 | 101 | 17 | 1 | 1 | 100 | 1 | 101 | 9.43e-59 | 172 | 94 | BAC0588\|arsR\|tr\|P74986\|P74986_YEREN |
| 522_chromosome | baeR | *Phytobacter diazotrophicus* | Pd-PT1 | | NHFOKC_01792 | BAC0039\|baeR\|sp\|P69228\|BAER_ECOLI | 93.75 | 240 | 15 | 0 | 1 | 240 | 1 | 240 | 7,63E-154 | 461 | 100 | BAC0039\|baeR\|sp\|P69228\|BAER_ECOLI |
| 522_chromosome | bcr | *Phytobacter diazotrophicus* | Pd-PT1 | | NHFOKC_01685 | BAC0041\|bcr\|sp\|P28246\|BCR_ECOLI | 85.859 | 396 | 56 | 0 | 1 | 396 | 1 | 396 | 0 | 662 | 99 | BAC0041\|bcr\|sp\|P28246\|BCR_ECOLI |
| 522_chromosome | bhsA/ycfR/com | *Phytobacter diazotrophicus* | Pd-PT1 | | NHFOKC_02168 | BAC0049\|bhsA/ycfR/comC\|sp\|P0AB40\|BHSA | 81.176 | 85 | 16 | 0 | 1 | 85 | 1 | 85 | 2,21E-31 | 141 | 100 | BAC0049\|bhsA/ycfR/comC\|sp\|P0AB40\|BHSA_ |
| 522_chromosome | copA | *Phytobacter diazotrophicus* | Pd-PT1 | | NHFOKC_04399 | BAC0725\|copA\|sp\|Q59385\|COPA_ECOLI | 85.252 | 834 | 122 | 1 | 1 | 833 | 1 | 834 | 0 | 1394 | 100 | BAC0725\|copA\|sp\|Q59385\|COPA_ECOLI |
| 522_chromosome | corA | *Phytobacter diazotrophicus* | Pd-PT1 | | NHFOKC_05450 | BAC0641\|corA\|sp\|P0A2R8\|CORA_SALTY | 95.253 | 316 | 15 | 0 | 1 | 316 | 1 | 316 | 0 | 616 | 100 | BAC0641\|corA\|sp\|P0A2R8\|CORA_SALTY |
| 522_chromosome | corC | *Phytobacter diazotrophicus* | Pd-PT1 | | NHFOKC_03968 | BAC0088\|corC\|sp\|P0A2L3\|CORC_SALTY | 93.836 | 292 | 17 | 1 | 1 | 291 | 1 | 292 | 0 | 529 | 100 | BAC0088\|corC\|sp\|P0A2L3\|CORC_SALTY |
| 522_chromosome | corD | *Phytobacter diazotrophicus* | Pd-PT1 | | NHFOKC_04844 | BAC0644\|corD\|sp\|Q56017\|APAG_SALTY | 84.8 | 125 | 19 | 0 | 1 | 125 | 1 | 125 | 2.34e-77 | 220 | 100 | BAC0644\|corD\|sp\|Q56017\|APAG_SALTY |
| 522_chromosome | cpxA | *Phytobacter diazotrophicus* | Pd-PT1 | | NHFOKC_05572 | BAC0532\|cpxA\|tr\|C4WZK5\|C4WZK5_KLEPN | 94.53 | 457 | 25 | 0 | 1 | 457 | 1 | 457 | 0 | 822 | 100 | BAC0532\|cpxA\|tr\|C4WZK5\|C4WZK5_KLEPN |
| 522_chromosome | cpxR | *Phytobacter diazotrophicus* | Pd-PT1 | | NHFOKC_05571 | BAC0533\|cpxR\|tr\|C4WZK6\|C4WZK6_KLEPN | 96.121 | 232 | 9 | 0 | 1 | 232 | 1 | 232 | 4.62e-155 | 425 | 100 | BAC0533\|cpxR\|tr\|C4WZK6\|C4WZK6_KLEPN |
| 522_chromosome | cueR/ybbI | *Phytobacter diazotrophicus* | Pd-PT1 | | NHFOKC_04357 | BAC0105\|cueR/ybbI\|sp\|P0A9G4\|CUER_ECO | 84.328 | 134 | 21 | 0 | 1 | 134 | 1 | 134 | 2.71e-86 | 243 | 97 | BAC0105\|cueR/ybbI\|sp\|P0A9G4\|CUER_ECOL |
| 522_chromosome | cutA | *Phytobacter diazotrophicus* | Pd-PT1 | | NHFOKC_05189 | BAC0113\|cutA\|sp\|P69488\|CUTA_ECOLI | 80.392 | 102 | 20 | 0 | 6 | 107 | 11 | 112 | 8.94e-61 | 177 | 95 | BAC0113\|cutA\|sp\|P69488\|CUTA_ECOLI |
| 522_chromosome | cutE/lnt | *Phytobacter diazotrophicus* | Pd-PT1 | | NHFOKC_03969 | BAC0115\|cutE/lnt\|sp\|P23930\|LNT_ECOLI | 83.398 | 512 | 85 | 0 | 1 | 512 | 1 | 512 | 0 | 882 | 100 | BAC0115\|cutE/lnt\|sp\|P23930\|LNT_ECOLI |
| 522_chromosome | dsbA | *Phytobacter diazotrophicus* | Pd-PT1 | | NHFOKC_05632 | BAC0136\|dsbA\|sp\|P0AEG4\|DSBA_ECOLI | 80.769 | 208 | 39 | 1 | 1 | 207 | 1 | 208 | 3,51E-114 | 360 | 100 | BAC0136\|dsbA\|sp\|P0AEG4\|DSBA_ECOLI |
| 522_chromosome | dsbB | *Phytobacter diazotrophicus* | Pd-PT1 | | NHFOKC_03305 | BAC0137\|dsbB\|sp\|P0A6M2\|DSBB_ECOLI | 82.955 | 176 | 30 | 0 | 1 | 176 | 1 | 176 | 1.18e-112 | 313 | 100 | BAC0137\|dsbB\|sp\|P0A6M2\|DSBB_ECOLI |
| 522_chromosome | dsbC | *Phytobacter diazotrophicus* | Pd-PT1 | | NHFOKC_00951 | BAC0138\|dsbC\|sp\|P0AEG6\|DSBC_ECOLI | 82.278 | 237 | 41 | 1 | 1 | 237 | 1 | 236 | 5,42E-135 | 412 | 100 | BAC0138\|dsbC\|sp\|P0AEG6\|DSBC_ECOLI |
| 522_chromosome | emmdR | *Phytobacter diazotrophicus* | Pd-PT1 | | NHFOKC_01919 | BAC0146\|emmdR\|tr\|D5CJ69\|D5CJ69_ENTC | 89.542 | 459 | 48 | 0 | 1 | 459 | 1 | 459 | 0 | 825 | 99 | BAC0146\|emmdR\|tr\|D5CJ69\|D5CJ69_ENTCC |
| 522_chromosome | emrA | *Phytobacter diazotrophicus* | Pd-PT1 | | NHFOKC_01219 | BAC0147\|emrA\|sp\|P27303\|EMRA_ECOLI | 83.077 | 390 | 66 | 0 | 1 | 390 | 1 | 390 | 0 | 659 | 100 | BAC0147\|emrA\|sp\|P27303\|EMRA_ECOLI |
| 522_chromosome | emrB | *Phytobacter diazotrophicus* | Pd-PT1 | | NHFOKC_01218 | BAC0148\|emrB\|sp\|P0AEJ0\|EMRB_ECOLI | 94.024 | 502 | 30 | 0 | 1 | 502 | 1 | 502 | 0 | 939 | 98 | BAC0148\|emrB\|sp\|P0AEJ0\|EMRB_ECOLI |
| 522_chromosome | emrD | *Phytobacter diazotrophicus* | Pd-PT1 | | NHFOKC_00027 | BAC0149\|emrD\|sp\|P31442\|EMRD_ECOLI | 82.308 | 390 | 69 | 0 | 1 | 390 | 1 | 390 | 0 | 566 | 94 | BAC0149\|emrD\|sp\|P31442\|EMRD_ECOLI |
| 522_chromosome | emrR | *Phytobacter diazotrophicus* | Pd-PT1 | | NHFOKC_01220 | BAC0559\|emrR\|sp\|P0ACR9\|MPRA_ECOLI | 91.429 | 175 | 15 | 0 | 1 | 175 | 1 | 175 | 1,52E-105 | 335 | 99 | BAC0559\|emrR\|sp\|P0ACR9\|MPRA_ECOLI |
| 522_chromosome | fabI | *Phytobacter diazotrophicus* | Pd-PT1 | | NHFOKC_02614 | BAC0156\|fabI\|sp\|P0AEK4\|FABI_ECOLI | 93.893 | 262 | 16 | 0 | 1 | 262 | 1 | 262 | 0 | 510 | 100 | BAC0156\|fabI\|sp\|P0AEK4\|FABI_ECOLI |
| 522_chromosome | fieF/yiip | *Phytobacter diazotrophicus* | Pd-PT1 | | NHFOKC_05569 | BAC0167\|fieF/yiip\|sp\|P69380\|FIEF_ECOLI | 88.356 | 292 | 34 | 0 | 1 | 292 | 1 | 292 | 0 | 516 | 99 | BAC0167\|fieF/yiip\|sp\|P69380\|FIEF_ECOLI |
| 522_chromosome | glpF | *Phytobacter diazotrophicus* | Pd-PT1 | | NHFOKC_05556 | BAC0181\|glpF\|sp\|P0AER0\|GLPF_ECOLI | 89.362 | 282 | 29 | 1 | 1 | 282 | 1 | 281 | 0 | 515 | 100 | BAC0181\|glpF\|sp\|P0AER0\|GLPF_ECOLI |
| 522_chromosome | ibpA | *Phytobacter diazotrophicus* | Pd-PT1 | | NHFOKC_00017 | BAC0194\|ibpA\|sp\|P0C054\|IBPA_ECOLI | 94.161 | 137 | 8 | 0 | 1 | 137 | 1 | 137 | 9,34E-80 | 265 | 100 | BAC0194\|ibpA\|sp\|P0C054\|IBPA_ECOLI |
| 522_chromosome | ibpB | *Phytobacter diazotrophicus* | Pd-PT1 | | NHFOKC_00018 | BAC0195\|ibpB\|sp\|P0C058\|IBPB_ECOLI | 80.986 | 142 | 27 | 0 | 1 | 142 | 1 | 142 | 2,54E-70 | 244 | 100 | BAC0195\|ibpB\|sp\|P0C058\|IBPB_ECOLI |
| 522_chromosome | iclR | *Phytobacter diazotrophicus* | Pd-PT1 | | NHFOKC_05349 | BAC0196\|iclR\|sp\|P16528\|ICLR_ECOLI | 87.591 | 274 | 34 | 0 | 1 | 274 | 1 | 274 | 0 | 497 | 99 | BAC0196\|iclR\|sp\|P16528\|ICLR_ECOLI |
| 522_chromosome | kexD | *Phytobacter diazotrophicus* | Pd-PT1 | | NHFOKC_02435 | BAC0492\|kexD\|tr\|A6TA71\|A6TA71_KLEP7 | 85.921 | 1037 | 146 | 0 | 1 | 1037 | 1 | 1037 | 0 | 1835 | 99 | BAC0492\|kexD\|tr\|A6TA71\|A6TA71_KLEP7 |
| 522_chromosome | kpnE | *Phytobacter diazotrophicus* | Pd-PT1 | | NHFOKC_02533 | BAC0476\|kpnE\|tr\|C4X7Z3\|C4X7Z3_KLEPN | 81.667 | 120 | 22 | 0 | 1 | 120 | 1 | 120 | 1.63e-65 | 189 | 100 | BAC0476\|kpnE\|tr\|C4X7Z3\|C4X7Z3_KLEPN |
| 522_chromosome | kpnF | *Phytobacter diazotrophicus* | Pd-PT1 | | NHFOKC_02534 | BAC0477\|kpnF\|tr\|C4X7Z4\|C4X7Z4_KLEPN | 83.486 | 109 | 18 | 0 | 1 | 109 | 1 | 109 | 6.4e-63 | 182 | 100 | BAC0477\|kpnF\|tr\|C4X7Z4\|C4X7Z4_KLEPN |
| 522_chromosome | kpnO | *Phytobacter diazotrophicus* | Pd-PT1 | | NHFOKC_01666 | BAC0529\|kpnO\|tr\|C4XBC3\|C4XBC3_KLEPN | 82.4 | 375 | 54 | 3 | 1 | 373 | 1 | 365 | 0 | 606 | 100 | BAC0529\|kpnO\|tr\|C4XBC3\|C4XBC3_KLEPN |
| 522_chromosome | marA | *Phytobacter diazotrophicus* | Pd-PT1 | | NHFOKC_02907 | BAC0560\|marA\|sp\|P0ACH5\|MARA_ECOLI | 92.126 | 127 | 10 | 0 | 1 | 127 | 1 | 127 | 2,63E-71 | 245 | 100 | BAC0560\|marA\|sp\|P0ACH5\|MARA_ECOLI |
| 522_chromosome | marR | *Phytobacter diazotrophicus* | Pd-PT1 | | NHFOKC_02906 | BAC0561\|marR\|sp\|P27245\|MARR_ECOLI | 86.806 | 144 | 19 | 0 | 11 | 154 | 1 | 144 | 8.17e-94 | 263 | 94 | BAC0561\|marR\|sp\|P27245\|MARR_ECOLI |
| 522_chromosome | mdfA/cmr | *Phytobacter diazotrophicus* | Pd-PT1 | | NHFOKC_03769 | BAC0208\|mdfA/cmr\|sp\|P0AEY8\|MDFA_ECO | 87.286 | 409 | 52 | 0 | 1 | 409 | 1 | 409 | 0 | 716 | 99 | BAC0208\|mdfA/cmr\|sp\|P0AEY8\|MDFA_ECOL |
| 522_chromosome | mdtB/yegN | *Phytobacter diazotrophicus* | Pd-PT1 | | NHFOKC_01796 | BAC0211\|mdtB/yegN\|sp\|P76398\|MDTB_ECO | 90.192 | 1040 | 102 | 0 | 1 | 1040 | 1 | 1040 | 0 | 1837 | 100 | BAC0211\|mdtB/yegN\|sp\|P76398\|MDTB_ECOL |
| 522_chromosome | mdtC/yegO | *Phytobacter diazotrophicus* | Pd-PT1 | | NHFOKC_01795 | BAC0212\|mdtC/yegO\|sp\|P76399\|MDTC_ECO | 89.561 | 1025 | 107 | 0 | 1 | 1025 | 1 | 1025 | 0 | 1819 | 100 | BAC0212\|mdtC/yegO\|sp\|P76399\|MDTC_ECO |
| 522_chromosome | mdtG/yceE | *Phytobacter diazotrophicus* | Pd-PT1 | | NHFOKC_02105 | BAC0215\|mdtG/yceE\|sp\|P25744\|MDTG_ECO | 83.168 | 404 | 68 | 0 | 2 | 405 | 5 | 408 | 0 | 660 | 99 | BAC0215\|mdtG/yceE\|sp\|P25744\|MDTG_ECO |
| 522_chromosome | mdtK/ydhE | *Phytobacter diazotrophicus* | Pd-PT1 | | NHFOKC_02333 | BAC0218\|mdtK/ydhE\|sp\|P37340\|MDTK_ECO | 89.278 | 457 | 49 | 0 | 1 | 457 | 1 | 457 | 0 | 814 | 100 | BAC0218\|mdtK/ydhE\|sp\|P37340\|MDTK_ECOL |
| 522_chromosome | mgtA | *Phytobacter diazotrophicus* | Pd-PT1 | | NHFOKC_05061 | BAC0087\|mgtA\|sp\|P0ABB8\|ATMA_ECOLI | 85.128 | 901 | 131 | 1 | 1 | 901 | 1 | 898 | 0 | 1600 | 100 | BAC0087\|mgtA\|sp\|P0ABB8\|ATMA_ECOLI |
| 522_chromosome | mntH/yfeP | *Phytobacter diazotrophicus* | Pd-PT1 | | NHFOKC_01494 | BAC0251\|mntH/yfeP\|sp\|P0A769\|MNTH_ECO | 90.291 | 412 | 40 | 0 | 1 | 412 | 1 | 412 | 0 | 731 | 100 | BAC0251\|mntH/yfeP\|sp\|P0A769\|MNTH_ECOL |
| 522_chromosome | mntP/yebN | *Phytobacter diazotrophicus* | Pd-PT1 | | NHFOKC_03332 | BAC0252\|mntP/yebN\|sp\|P76264\|MNTP_ECO | 82.796 | 186 | 32 | 0 | 1 | 186 | 1 | 186 | 2.72e-113 | 316 | 99 | BAC0252\|mntP/yebN\|sp\|P76264\|MNTP_ECO |
| 522_chromosome | mntR | *Phytobacter diazotrophicus* | Pd-PT1 | | NHFOKC_03827 | BAC0253\|mntR\|sp\|P0A9F1\|MNTR_ECOLI | 89.542 | 153 | 15 | 1 | 1 | 152 | 1 | 153 | 6,73E-81 | 269 | 97 | BAC0253\|mntR\|sp\|P0A9F1\|MNTR_ECOLI |
| 522_chromosome | modA | *Phytobacter diazotrophicus* | Pd-PT1 | | NHFOKC_03885 | BAC0609\|modA\|sp\|P37329\|MODA_ECOLI | 83.529 | 255 | 42 | 0 | 1 | 255 | 1 | 255 | 6.3e-160 | 439 | 99 | BAC0609\|modA\|sp\|P37329\|MODA_ECOLI |
| 522_chromosome | modB | *Phytobacter diazotrophicus* | Pd-PT1 | | NHFOKC_03884 | BAC0610\|modB\|sp\|P0AF01\|MODB_ECOLI | 91.703 | 229 | 19 | 0 | 1 | 229 | 1 | 229 | 1.23e-140 | 388 | 100 | BAC0610\|modB\|sp\|P0AF01\|MODB_ECOLI |
| 522_chromosome | modC | *Phytobacter diazotrophicus* | Pd-PT1 | | NHFOKC_03883 | BAC0611\|modC\|sp\|P09833\|MODC_ECOLI | 85.795 | 352 | 50 | 0 | 1 | 352 | 1 | 352 | 0 | 583 | 100 | BAC0611\|modC\|sp\|P09833\|MODC_ECOLI |
| 522_chromosome | modE | *Phytobacter diazotrophicus* | Pd-PT1 | | NHFOKC_03888 | BAC0608\|modE\|sp\|P0A9G8\|MODE_ECOLI | 82.061 | 262 | 47 | 0 | 1 | 262 | 1 | 262 | 1.69e-141 | 393 | 100 | BAC0608\|modE\|sp\|P0A9G8\|MODE_ECOLI |
| 522_chromosome | nfsA | *Phytobacter diazotrophicus* | Pd-PT1 | | NHFOKC_03753 | BAC0540\|nfsA\|sp\|P17117\|NFSA_ECOLI | 81.667 | 240 | 44 | 0 | 1 | 240 | 1 | 240 | 3,13E-128 | 398 | 100 | BAC0540\|nfsA\|sp\|P17117\|NFSA_ECOLI |
| 522_chromosome | nikA | *Phytobacter diazotrophicus* | Pd-PT1 | | NHFOKC_00321 | BAC0270\|nikA\|sp\|P33590\|NIKA_ECOLI | 80.88 | 523 | 100 | 0 | 1 | 523 | 2 | 524 | 0 | 899 | 100 | BAC0270\|nikA\|sp\|P33590\|NIKA_ECOLI |
| 522_chromosome | nikB | *Phytobacter diazotrophicus* | Pd-PT1 | | NHFOKC_00320 | BAC0271\|nikB\|sp\|P33591\|NIKB_ECOLI | 84.076 | 314 | 50 | 0 | 1 | 314 | 1 | 314 | 0 | 548 | 100 | BAC0271\|nikB\|sp\|P33591\|NIKB_ECOLI |
| 522_chromosome | nikC | *Phytobacter diazotrophicus* | Pd-PT1 | | NHFOKC_00319 | BAC0272\|nikC\|sp\|P0AFA9\|NIKC_ECOLI | 84.477 | 277 | 43 | 0 | 1 | 277 | 1 | 277 | 5.59e-163 | 449 | 100 | BAC0272\|nikC\|sp\|P0AFA9\|NIKC_ECOLI |
| 522_chromosome | nikR | *Phytobacter diazotrophicus* | Pd-PT1 | | NHFOKC_00316 | BAC0275\|nikR\|sp\|P0A6Z6\|NIKR_ECOLI | 81.818 | 132 | 24 | 0 | 1 | 132 | 1 | 132 | 2.55e-68 | 198 | 89 | BAC0275\|nikR\|sp\|P0A6Z6\|NIKR_ECOLI |
| 522_chromosome | oqxA | *Phytobacter diazotrophicus* | Pd-PT1 | | NHFOKC_03196 | BAC0294\|oqxA\|tr\|Q69HW3\|Q69HW3_ECOL | 90.537 | 391 | 37 | 0 | 1 | 391 | 1 | 391 | 0 | 684 | 100 | BAC0294\|oqxA\|tr\|Q69HW3\|Q69HW3_ECOLX |
| 522_chromosome | oqxB | *Phytobacter diazotrophicus* | Pd-PT1 | | NHFOKC_03197 | BAC0295\|oqxB\|tr\|Q69HW2\|Q69HW2_ECOL | 96.952 | 1050 | 32 | 0 | 1 | 1050 | 1 | 1050 | 0 | 2056 | 100 | BAC0295\|oqxB\|tr\|Q69HW2\|Q69HW2_ECOLX |
| 522_chromosome | ostA/lptD | *Phytobacter diazotrophicus* | Pd-PT1 | | NHFOKC_04840 | BAC0296\|ostA/lptD\|sp\|P31554\|LPTD_ECOLI | 82.398 | 784 | 134 | 3 | 9 | 788 | 1 | 784 | 0 | 1366 | 99 | BAC0296\|ostA/lptD\|sp\|P31554\|LPTD_ECOLI |
| 522_chromosome | oxyRkp | *Phytobacter diazotrophicus* | Pd-PT1 | | NHFOKC_05518 | BAC0536\|oxyRkp\|tr\|C4WZN6\|C4WZN6_KLE | 97.705 | 305 | 7 | 0 | 1 | 305 | 1 | 305 | 0 | 611 | 100 | BAC0536\|oxyRkp\|tr\|C4WZN6\|C4WZN6_KLEP |
| 522_chromosome | pcoA | *Phytobacter diazotrophicus* | Pd-PT1 | | NHFOKC_02040 | BAC0303\|pcoA\|sp\|Q47452\|PCOA_ECOLX | 100 | 605 | 0 | 0 | 1 | 605 | 1 | 605 | 0 | 1255 | 100 | BAC0303\|pcoA\|sp\|Q47452\|PCOA_ECOLX |
| 522_chromosome | pcoB | *Phytobacter diazotrophicus* | Pd-PT1 | | NHFOKC_02041 | BAC0304\|pcoB\|sp\|Q47453\|PCOB_ECOLX | 100 | 296 | 0 | 0 | 3 | 298 | 1 | 296 | 0 | 609 | 99 | BAC0304\|pcoB\|sp\|Q47453\|PCOB_ECOLX |
| 522_chromosome | pcoC | *Phytobacter diazotrophicus* | Pd-PT1 | | NHFOKC_02042 | BAC0305\|pcoC\|sp\|Q47454\|PCOC_ECOLX | 100 | 126 | 0 | 0 | 1 | 126 | 1 | 126 | 1,04E-75 | 256 | 100 | BAC0305\|pcoC\|sp\|Q47454\|PCOC_ECOLX |
| 522_chromosome | pcoD | *Phytobacter diazotrophicus* | Pd-PT1 | | NHFOKC_02043 | BAC0306\|pcoD\|sp\|Q47455\|PCOD_ECOLX | 99.676 | 309 | 1 | 0 | 1 | 309 | 1 | 309 | 0 | 611 | 100 | BAC0306\|pcoD\|sp\|Q47455\|PCOD_ECOLX |
| 522_chromosome | pcoE | *Phytobacter diazotrophicus* | Pd-PT1 | | NHFOKC_02046 | BAC0307\|pcoE\|sp\|Q47459\|PCOE_ECOLX | 90.972 | 144 | 13 | 0 | 1 | 144 | 1 | 144 | 1.94e-83 | 237 | 100 | BAC0307\|pcoE\|sp\|Q47459\|PCOE_ECOLX |
| 522_chromosome | pcoR | *Phytobacter diazotrophicus* | Pd-PT1 | | NHFOKC_02044 | BAC0308\|pcoR\|sp\|Q47456\|PCOR_ECOLX | 99.558 | 226 | 1 | 0 | 1 | 226 | 1 | 226 | 4.31e-167 | 455 | 100 | BAC0308\|pcoR\|sp\|Q47456\|PCOR_ECOLX |
| 522_chromosome | pcoS | *Phytobacter diazotrophicus* | Pd-PT1 | | NHFOKC_02045 | BAC0309\|pcoS\|sp\|Q47457\|PCOS_ECOLX | 98.712 | 466 | 6 | 0 | 1 | 466 | 1 | 466 | 0 | 945 | 100 | BAC0309\|pcoS\|sp\|Q47457\|PCOS_ECOLX |
| 522_chromosome | phoB | *Phytobacter diazotrophicus* | Pd-PT1 | | NHFOKC_02186 | BAC0530\|phoB\|tr\|C4X6T6\|C4X6T6_KLEPN | 90.991 | 222 | 20 | 0 | 1 | 222 | 15 | 236 | 3,26E-136 | 417 | 99 | BAC0530\|phoB\|tr\|C4X6T6\|C4X6T6_KLEPN |
| 522_chromosome | phoR | *Phytobacter diazotrophicus* | Pd-PT1 | | NHFOKC_02185 | BAC0531\|phoR\|tr\|C4X6T5\|C4X6T5_KLEPN | 81.59 | 478 | 87 | 1 | 1 | 477 | 5 | 482 | 0 | 827 | 99 | BAC0531\|phoR\|tr\|C4X6T5\|C4X6T5_KLEPN |
| 522_chromosome | pitA | *Phytobacter diazotrophicus* | Pd-PT1 | | NHFOKC_00269 | BAC0312\|pitA\|sp\|P0AFJ7\|PITA_ECOLI | 85.972 | 499 | 69 | 1 | 1 | 498 | 1 | 499 | 0 | 844 | 100 | BAC0312\|pitA\|sp\|P0AFJ7\|PITA_ECOLI |
| 522_chromosome | pstA | *Phytobacter diazotrophicus* | Pd-PT1 | | NHFOKC_05673 | BAC0315\|pstA\|sp\|P07654\|PSTA_ECOLI | 91.525 | 295 | 25 | 0 | 1 | 295 | 1 | 295 | 0 | 544 | 100 | BAC0315\|pstA\|sp\|P07654\|PSTA_ECOLI |
| 522_chromosome | pstB | *Phytobacter diazotrophicus* | Pd-PT1 | | NHFOKC_05674 | BAC0316\|pstB\|sp\|P0AAH0\|PSTB_ECOLI | 97.276 | 257 | 7 | 0 | 1 | 257 | 1 | 257 | 0 | 526 | 100 | BAC0316\|pstB\|sp\|P0AAH0\|PSTB_ECOLI |
| 522_chromosome | pstC | *Phytobacter diazotrophicus* | Pd-PT1 | | NHFOKC_05672 | BAC0317\|pstC\|sp\|P0AGH8\|PSTC_ECOLI | 94.984 | 319 | 16 | 0 | 1 | 319 | 1 | 319 | 0 | 594 | 100 | BAC0317\|pstC\|sp\|P0AGH8\|PSTC_ECOLI |
| 522_chromosome | pstS | *Phytobacter diazotrophicus* | Pd-PT1 | | NHFOKC_05671 | BAC0318\|pstS\|sp\|P0AG82\|PSTS_ECOLI | 87.861 | 346 | 42 | 0 | 1 | 346 | 1 | 346 | 0 | 602 | 100 | BAC0318\|pstS\|sp\|P0AG82\|PSTS_ECOLI |
| 522_chromosome | rcnR/yohL | *Phytobacter diazotrophicus* | Pd-PT1 | | NHFOKC_01343 | BAC0332\|rcnR/yohL\|sp\|P64530\|RCNR_ECO | 87.778 | 90 | 11 | 0 | 1 | 90 | 1 | 90 | 2,23E-39 | 161 | 100 | BAC0332\|rcnR/yohL\|sp\|P64530\|RCNR_ECOL |
| 522_chromosome | robA | *Phytobacter diazotrophicus* | Pd-PT1 | | NHFOKC_04917 | BAC0334\|robA\|sp\|P0ACI0\|ROB_ECOLI | 81.315 | 289 | 54 | 0 | 1 | 289 | 1 | 289 | 2,26E-164 | 494 | 100 | BAC0334\|robA\|sp\|P0ACI0\|ROB_ECOLI |
| 522_chromosome | rpoS | *Phytobacter diazotrophicus* | Pd-PT1 | | NHFOKC_01125 | BAC0335\|rpoS\|sp\|P35540\|RPOS_SHIFL | 98.788 | 330 | 4 | 0 | 1 | 330 | 1 | 330 | 0 | 652 | 100 | BAC0335\|rpoS\|sp\|P35540\|RPOS_SHIFL |
| 522_chromosome | silA | *Phytobacter diazotrophicus* | Pd-PT1 | | NHFOKC_02033 | BAC0341\|silA\|sp\|Q9ZHC9\|SILA_SALTM | 99.332 | 1048 | 7 | 0 | 1 | 1048 | 1 | 1048 | 0 | 2106 | 100 | BAC0341\|silA\|sp\|Q9ZHC9\|SILA_SALTM |
| 522_chromosome | silB | *Phytobacter diazotrophicus* | Pd-PT1 | | NHFOKC_02032 | BAC0342\|silB\|sp\|Q9ZHD0\|SILB_SALTM | 96.279 | 430 | 16 | 0 | 1 | 430 | 1 | 430 | 0 | 858 | 100 | BAC0342\|silB\|sp\|Q9ZHD0\|SILB_SALTM |
| 522_chromosome | silC | *Phytobacter diazotrophicus* | Pd-PT1 | | NHFOKC_02030 | BAC0343\|silC\|sp\|Q9ZHD2\|SILC_SALTM | 96.746 | 461 | 15 | 0 | 1 | 461 | 1 | 461 | 0 | 908 | 100 | BAC0343\|silC\|sp\|Q9ZHD2\|SILC_SALTM |
| 522_chromosome | silE | *Phytobacter diazotrophicus* | Pd-PT1 | | NHFOKC_02027 | BAC0344\|silE\|sp\|Q9Z4N3\|SILE_SALTM | 80.42 | 143 | 28 | 0 | 1 | 143 | 1 | 143 | 1.19e-84 | 239 | 100 | BAC0344\|silE\|sp\|Q9Z4N3\|SILE_SALTM |
| 522_chromosome | silF | *Phytobacter diazotrophicus* | Pd-PT1 | | NHFOKC_02031 | tr\|R4WBT7\|R4WBT7_KLEPN | 97.436 | 117 | 3 | 0 | 1 | 117 | 1 | 117 | 1.37e-82 | 232 | 100 | tr\|R4WBT7\|R4WBT7_KLEPN |
| 522_chromosome | silP | *Phytobacter diazotrophicus* | Pd-PT1 | | NHFOKC_02035 | BAC0346\|silP\|sp\|Q9ZHC7\|SILP_SALTM | 98.157 | 814 | 14 | 1 | 1 | 813 | 11 | 824 | 0 | 1625 | 100 | BAC0346\|silP\|sp\|Q9ZHC7\|SILP_SALTM |
| 522_chromosome | silR | *Phytobacter diazotrophicus* | Pd-PT1 | | NHFOKC_02029 | BAC0347\|silR\|sp\|Q9ZHD3\|SILR_SALTM | 92.982 | 228 | 14 | 2 | 1 | 226 | 1 | 228 | 1,07E-136 | 419 | 100 | BAC0347\|silR\|sp\|Q9ZHD3\|SILR_SALTM |
| 522_chromosome | silS | *Phytobacter diazotrophicus* | Pd-PT1 | | NHFOKC_02028 | BAC0348\|silS\|sp\|Q9ZHD4\|SILS_SALTM | 92.713 | 494 | 32 | 3 | 1 | 490 | 1 | 494 | 0 | 922 | 99 | BAC0348\|silS\|sp\|Q9ZHD4\|SILS_SALTM |
| 522_chromosome | smdA | *Phytobacter diazotrophicus* | Pd-PT1 | | NHFOKC_04453 | BAC0353\|smdA\|tr\|A7VN01\|A7VN01_SERMA | 81.261 | 587 | 110 | 0 | 1 | 587 | 1 | 587 | 0 | 951 | 100 | BAC0353\|smdA\|tr\|A7VN01\|A7VN01_SERMA |

| | | | | | | | | | | | | | | | | | | |
|---|---|---|---|---|---|---|---|---|---|---|---|---|---|---|---|---|---|---|
| 522_chromosome | sodA | *Phytobacter diazotrophicus* | Pd-PT1 | | NHFOKC_05576 | BAC0368\|sodA\|sp\|P00448\|SODM_ECOLI | 97.087 | 206 | 6 | 0 | 1 | 206 | 1 | 206 | 1,32E-136 | 417 | 100 | BAC0368\|sodA\|sp\|P00448\|SODM_ECOLI |
| 522_chromosome | sodB | *Phytobacter diazotrophicus* | Pd-PT1 | | NHFOKC_02344 | BAC0707\|sodB\|sp\|P0AGD3\|SODF_ECOLI | 90.674 | 193 | 18 | 0 | 1 | 193 | 1 | 193 | 2,05E-117 | 367 | 100 | BAC0707\|sodB\|sp\|P0AGD3\|SODF_ECOLI |
| 522_chromosome | soxR | *Phytobacter diazotrophicus* | Pd-PT1 | | NHFOKC_05287 | BAC0370\|soxR\|sp\|P0ACS2\|SOXR_ECOLI | 88.816 | 152 | 17 | 0 | 1 | 152 | 1 | 152 | 7,89E-86 | 281 | 100 | BAC0370\|soxR\|sp\|P0ACS2\|SOXR_ECOLI |
| 522_chromosome | soxS | *Phytobacter diazotrophicus* | Pd-PT1 | | NHFOKC_05288 | BAC0371\|soxS\|sp\|P0A9E2\|SOXS_ECOLI | 90.476 | 105 | 10 | 0 | 1 | 105 | 1 | 105 | 3.8e-69 | 197 | 98 | BAC0371\|soxS\|sp\|P0A9E2\|SOXS_ECOLI |
| 522_chromosome | sugE | *Phytobacter diazotrophicus* | Pd-PT1 | | NHFOKC_05174 | BAC0378\|sugE\|sp\|P69937\|SUGE_ECOLI | 87.5 | 104 | 13 | 0 | 1 | 104 | 1 | 104 | 3.32e-59 | 172 | 99 | BAC0378\|sugE\|sp\|P69937\|SUGE_ECOLI |
| 522_chromosome | tolC | *Phytobacter diazotrophicus* | Pd-PT1 | | NHFOKC_00780 | BAC0393\|tolC\|sp\|P02930\|TOLC_ECOLI | 86.57 | 484 | 61 | 2 | 1 | 480 | 1 | 484 | 0 | 825 | 99 | BAC0393\|tolC\|sp\|P02930\|TOLC_ECOLI |
| 522_chromosome | ychH | *Phytobacter diazotrophicus* | Pd-PT1 | | NHFOKC_03015 | BAC0434\|ychH\|sp\|P0AB49\|YCHH_ECOLI | 88.043 | 92 | 10 | 1 | 1 | 91 | 1 | 92 | 9,57E-32 | 140 | 100 | BAC0434\|ychH\|sp\|P0AB49\|YCHH_ECOLI |
| 522_chromosome | yieF | *Phytobacter diazotrophicus* | Pd-PT1 | | NHFOKC_05681 | BAC0541\|yieF\|sp\|P0AGE6\|YIEF_ECOLI | 86.631 | 187 | 25 | 0 | 1 | 187 | 1 | 187 | 2.32e-122 | 338 | 99 | BAC0541\|yieF\|sp\|P0AGE6\|YIEF_ECOLI |
| 522_chromosome | zntR/yhdM | *Phytobacter diazotrophicus* | Pd-PT1 | | NHFOKC_00491 | BAC0462\|zntR/yhdM\|sp\|P0ACS5\|ZNTR_ECO | 86.861 | 137 | 18 | 0 | 1 | 137 | 1 | 137 | 9.85e-90 | 252 | 99 | BAC0462\|zntR/yhdM\|sp\|P0ACS5\|ZNTR_ECO |
| 522_chromosome | znuB/yebI | *Phytobacter diazotrophicus* | Pd-PT1 | | NHFOKC_03377 | BAC0464\|znuB/yebI\|sp\|P39832\|ZNUB_ECOL | 93.103 | 261 | 18 | 0 | 1 | 261 | 1 | 261 | 2,35E-158 | 476 | 100 | BAC0464\|znuB/yebI\|sp\|P39832\|ZNUB_ECOLI |
| 522_chromosome | znuC/yebM | *Phytobacter diazotrophicus* | Pd-PT1 | | NHFOKC_03376 | BAC0465\|znuC/yebM\|sp\|P0A9X1\|ZNUC_EC | 88 | 250 | 30 | 0 | 1 | 250 | 1 | 250 | 2,53E-148 | 450 | 99 | BAC0465\|znuC/yebM\|sp\|P0A9X1\|ZNUC_ECO |
| 522_chromosome | zraR/hydH | *Phytobacter diazotrophicus* | Pd-PT1 | | NHFOKC_05366 | BAC0467\|zraR/hydH\|sp\|P14375\|ZRAR_ECO | 83.296 | 443 | 72 | 1 | 1 | 443 | 1 | 441 | 0 | 745 | 100 | BAC0467\|zraR/hydH\|sp\|P14375\|ZRAR_ECOL |
| 522_chromosome | zupT/ygiE | *Phytobacter diazotrophicus* | Pd-PT1 | | NHFOKC_00776 | BAC0469\|zupT/ygiE\|sp\|P0A8H3\|ZUPT_ECO | 88.803 | 259 | 27 | 1 | 1 | 259 | 1 | 257 | 9,00E-142 | 431 | 100 | BAC0469\|zupT/ygiE\|sp\|P0A8H3\|ZUPT_ECOL |
| 522_chromosome | zur/yjbK | *Phytobacter diazotrophicus* | Pd-PT1 | | NHFOKC_05308 | BAC0470\|zur/yjbK\|sp\|P0AC51\|ZUR_ECOLI | 88.304 | 171 | 20 | 0 | 1 | 171 | 1 | 171 | 2.17e-114 | 317 | 100 | BAC0470\|zur/yjbK\|sp\|P0AC51\|ZUR_ECOLI |
| 522_plasmid | merA | *Phytobacter diazotrophicus* | Pd-PT1 | 1 | ACHCGI_0048 | sp\|P94702\|MERA_ENTAG | 99.465 | 561 | 3 | 0 | 1 | 561 | 1 | 561 | 0 | 1131 | 100 | sp\|P94702\|MERA_ENTAG |
| 522_plasmid | merC | *Phytobacter diazotrophicus* | Pd-PT1 | 1 | ACHCGI_0049 | BAC0664\|merC\|tr\|O66048\|O66048_PSEST | 80.142 | 141 | 28 | 0 | 1 | 141 | 1 | 141 | 2,01E-63 | 226 | 100 | BAC0664\|merC\|tr\|O66048\|O66048_PSEST |
| 522_plasmid | merD | *Phytobacter diazotrophicus* | Pd-PT1 | 1 | ACHCGI_0047 | sp\|P0A2Q7\|MERD_ENTAG | 100 | 121 | 0 | 0 | 1 | 121 | 1 | 121 | 1.72e-83 | 235 | 100 | sp\|P0A2Q7\|MERD_ENTAG |
| 522_plasmid | merE | *Phytobacter diazotrophicus* | Pd-PT1 | 1 | ACHCGI_0046 | BAC0672\|merE\|tr\|Q79BE4\|Q79BE4_PSEST | 96.154 | 78 | 3 | 0 | 1 | 78 | 1 | 78 | 2,00E-51 | 150 | 100 | BAC0672\|merE\|tr\|Q79BE4\|Q79BE4_PSEST |
| 522_plasmid | merP | *Phytobacter diazotrophicus* | Pd-PT1 | 1 | ACHCGI_0050 | sp\|P0A218\|MERP_ENTCL | 100 | 91 | 0 | 0 | 1 | 91 | 1 | 91 | 9,90E-49 | 182 | 100 | sp\|P0A218\|MERP_ENTCL |
| 522_plasmid | merR | *Phytobacter diazotrophicus* | Pd-PT1 | 1 | ACHCGI_0052 | BAC0689\|merR\|tr\|Q934S8\|Q934S8_THIFE | 88.742 | 151 | 17 | 0 | 1 | 151 | 1 | 151 | 1.76e-98 | 275 | 100 | BAC0689\|merR\|tr\|Q934S8\|Q934S8_THIFE |
| 522_plasmid | merT | *Phytobacter diazotrophicus* | Pd-PT1 | 1 | ACHCGI_0051 | sp\|P94700\|MERT_ENTAG | 100 | 120 | 0 | 0 | 2 | 121 | 7 | 126 | 2.75e-84 | 237 | 99 | sp\|P94700\|MERT_ENTAG |
| 522_plasmid | qacEdelta1 | *Phytobacter diazotrophicus* | Pd-PT1 | 1 | ACHCGI_0022 | BAC0323\|qacEdelta1\|tr\|Q7BQY4\|Q7BQY4_P | 100 | 115 | 0 | 0 | 1 | 115 | 1 | 115 | 2,07E-61 | 219 | 100 | BAC0323\|qacEdelta1\|tr\|Q7BQY4\|Q7BQY4_PS |
| 5691_chromosome | acrA | *Phytobacter ursingii* | Pu-PT4e | | AAPFIK_05510 | BAC0005\|acrA\|sp\|P0AE06\|ACRA_ECOLI | 84.962 | 399 | 58 | 1 | 1 | 399 | 1 | 397 | 0 | 650 | 100 | BAC0005\|acrA\|sp\|P0AE06\|ACRA_ECOLI |
| 5691_chromosome | acrB | *Phytobacter ursingii* | Pu-PT4e | | AAPFIK_05509 | BAC0006\|acrB\|sp\|P31224\|ACRB_ECOLI | 89.418 | 1049 | 111 | 0 | 1 | 1049 | 1 | 1049 | 0 | 1913 | 100 | BAC0006\|acrB\|sp\|P31224\|ACRB_ECOLI |
| 5691_chromosome | acrD | *Phytobacter ursingii* | Pu-PT4e | | AAPFIK_02673 | BAC0563\|acrD\|tr\|Q8ZN77\|Q8ZN77_SALTY | 90.531 | 1035 | 98 | 0 | 1 | 1035 | 1 | 1035 | 0 | 1940 | 99 | BAC0563\|acrD\|tr\|Q8ZN77\|Q8ZN77_SALTY |
| 5691_chromosome | actP/yjcG | *Phytobacter ursingii* | Pu-PT4e | | AAPFIK_04710 | BAC0564\|actP/yjcG\|sp\|P32705\|ACTP_ECOL | 91.075 | 549 | 49 | 0 | 1 | 549 | 1 | 549 | 0 | 1011 | 100 | BAC0564\|actP/yjcG\|sp\|P32705\|ACTP_ECOLI |
| 5691_chromosome | arsA | *Phytobacter ursingii* | Pu-PT4e | | AAPFIK_01032 | BAC0030\|arsA\|sp\|P52145\|ARSA2_ECOLX | 99.142 | 583 | 5 | 0 | 1 | 583 | 1 | 583 | 0 | 1181 | 100 | BAC0030\|arsA\|sp\|P52145\|ARSA2_ECOLX |
| 5691_chromosome | arsA | *Phytobacter ursingii* | Pu-PT4e | | AAPFIK_01389 | BAC0030\|arsA\|sp\|P52145\|ARSA2_ECOLX | 99.142 | 583 | 5 | 0 | 1 | 583 | 1 | 583 | 0 | 1181 | 100 | BAC0030\|arsA\|sp\|P52145\|ARSA2_ECOLX |
| 5691_chromosome | arsB | *Phytobacter ursingii* | Pu-PT4e | | AAPFIK_01033 | BAC0576\|arsB\|sp\|P52146\|ARSB2_ECOLX | 99.534 | 429 | 2 | 0 | 1 | 429 | 1 | 429 | 0 | 822 | 100 | BAC0576\|arsB\|sp\|P52146\|ARSB2_ECOLX |
| 5691_chromosome | arsB | *Phytobacter ursingii* | Pu-PT4e | | AAPFIK_01388 | BAC0576\|arsB\|sp\|P52146\|ARSB2_ECOLX | 99.534 | 429 | 2 | 0 | 1 | 429 | 1 | 429 | 0 | 822 | 100 | BAC0576\|arsB\|sp\|P52146\|ARSB2_ECOLX |
| 5691_chromosome | arsC | *Phytobacter ursingii* | Pu-PT4e | | AAPFIK_01034 | BAC0583\|arsC\|sp\|P52147\|ARSC2_ECOLX | 99.291 | 141 | 1 | 0 | 1 | 141 | 1 | 141 | 1.43e-102 | 285 | 100 | BAC0583\|arsC\|sp\|P52147\|ARSC2_ECOLX |
| 5691_chromosome | arsC | *Phytobacter ursingii* | Pu-PT4e | | AAPFIK_01387 | BAC0583\|arsC\|sp\|P52147\|ARSC2_ECOLX | 99.291 | 141 | 1 | 0 | 1 | 141 | 1 | 141 | 1.43e-102 | 285 | 100 | BAC0583\|arsC\|sp\|P52147\|ARSC2_ECOLX |
| 5691_chromosome | arsD | *Phytobacter ursingii* | Pu-PT4e | | AAPFIK_01031 | BAC0587\|arsD\|sp\|P52148\|ARSD2_ECOLX | 98.333 | 120 | 2 | 0 | 1 | 120 | 1 | 120 | 1,76E-71 | 245 | 100 | BAC0587\|arsD\|sp\|P52148\|ARSD2_ECOLX |
| 5691_chromosome | arsD | *Phytobacter ursingii* | Pu-PT4e | | AAPFIK_01390 | BAC0587\|arsD\|sp\|P52148\|ARSD2_ECOLX | 98.333 | 120 | 2 | 0 | 1 | 120 | 1 | 120 | 1,76E-71 | 245 | 100 | BAC0587\|arsD\|sp\|P52148\|ARSD2_ECOLX |
| 5691_chromosome | arsR | *Phytobacter ursingii* | Pu-PT4e | | AAPFIK_01030 | BAC0591\|arsR\|sp\|P52144\|ARSR2_ECOLX | 100 | 117 | 0 | 0 | 1 | 117 | 1 | 117 | 2.09e-84 | 237 | 100 | BAC0591\|arsR\|sp\|P52144\|ARSR2_ECOLX |
| 5691_chromosome | arsR | *Phytobacter ursingii* | Pu-PT4e | | AAPFIK_01391 | BAC0591\|arsR\|sp\|P52144\|ARSR2_ECOLX | 100 | 117 | 0 | 0 | 1 | 117 | 1 | 117 | 2.09e-84 | 237 | 100 | BAC0591\|arsR\|sp\|P52144\|ARSR2_ECOLX |
| 5691_chromosome | baeR | *Phytobacter ursingii* | Pu-PT4e | | AAPFIK_02379 | BAC0039\|baeR\|sp\|P69228\|BAER_ECOLI | 93.333 | 240 | 16 | 0 | 1 | 240 | 1 | 240 | 1,82E-151 | 457 | 100 | BAC0039\|baeR\|sp\|P69228\|BAER_ECOLI |
| 5691_chromosome | bcr | *Phytobacter ursingii* | Pu-PT4e | | AAPFIK_02472 | BAC0041\|bcr\|sp\|P28246\|BCR_ECOLI | 86.364 | 396 | 54 | 0 | 1 | 396 | 1 | 396 | 0 | 663 | 99 | BAC0041\|bcr\|sp\|P28246\|BCR_ECOLI |
| 5691_chromosome | bhsA/ycfR/com | *Phytobacter ursingii* | Pu-PT4e | | AAPFIK_01958 | BAC0049\|bhsA/ycfR/comC\|sp\|P0AB40\|BHSA | 81.176 | 85 | 16 | 0 | 1 | 85 | 1 | 85 | 8.06e-48 | 142 | 100 | BAC0049\|bhsA/ycfR/comC\|sp\|P0AB40\|BHSA_ |
| 5691_chromosome | copA | *Phytobacter ursingii* | Pu-PT4e | | AAPFIK_05532 | BAC0725\|copA\|sp\|Q59385\|COPA_ECOLI | 84.892 | 834 | 125 | 1 | 1 | 833 | 1 | 834 | 0 | 1397 | 100 | BAC0725\|copA\|sp\|Q59385\|COPA_ECOLI |
| 5691_chromosome | corA | *Phytobacter ursingii* | Pu-PT4e | | AAPFIK_03822 | BAC0641\|corA\|sp\|P0A2R8\|CORA_SALTY | 95.253 | 316 | 15 | 0 | 1 | 316 | 1 | 316 | 0 | 616 | 100 | BAC0641\|corA\|sp\|P0A2R8\|CORA_SALTY |
| 5691_chromosome | corC | *Phytobacter ursingii* | Pu-PT4e | | AAPFIK_00157 | BAC0088\|corC\|sp\|P0A2L3\|CORC_SALTY | 94.178 | 292 | 16 | 1 | 1 | 291 | 1 | 292 | 0 | 529 | 100 | BAC0088\|corC\|sp\|P0A2L3\|CORC_SALTY |
| 5691_chromosome | corD | *Phytobacter ursingii* | Pu-PT4e | | AAPFIK_05074 | BAC0644\|corD\|sp\|Q56017\|APAG_SALTY | 85.6 | 125 | 18 | 0 | 1 | 125 | 1 | 125 | 1,25E-61 | 221 | 100 | BAC0644\|corD\|sp\|Q56017\|APAG_SALTY |
| 5691_chromosome | cpxA | *Phytobacter ursingii* | Pu-PT4e | | AAPFIK_04347 | BAC0532\|cpxA\|tr\|C4WZK5\|C4WZK5_KLEPN | 94.092 | 457 | 27 | 0 | 1 | 457 | 1 | 457 | 0 | 817 | 100 | BAC0532\|cpxA\|tr\|C4WZK5\|C4WZK5_KLEPN |
| 5691_chromosome | cpxR | *Phytobacter ursingii* | Pu-PT4e | | AAPFIK_04348 | BAC0533\|cpxR\|tr\|C4WZK6\|C4WZK6_KLEPN | 96.121 | 232 | 9 | 0 | 1 | 232 | 1 | 232 | 4.62e-155 | 425 | 100 | BAC0533\|cpxR\|tr\|C4WZK6\|C4WZK6_KLEPN |
| 5691_chromosome | cueR/ybbI | *Phytobacter ursingii* | Pu-PT4e | | AAPFIK_05533 | BAC0105\|cueR/ybbI\|sp\|P0A9G4\|CUER_ECO | 85.075 | 134 | 20 | 0 | 1 | 134 | 1 | 134 | 9,91E-72 | 244 | 96 | BAC0105\|cueR/ybbI\|sp\|P0A9G4\|CUER_ECOL |
| 5691_chromosome | cutE/lnt | *Phytobacter ursingii* | Pu-PT4e | | AAPFIK_00156 | BAC0115\|cutE/lnt\|sp\|P23930\|LNT_ECOLI | 83.953 | 511 | 82 | 0 | 1 | 511 | 1 | 511 | 0 | 886 | 99 | BAC0115\|cutE/lnt\|sp\|P23930\|LNT_ECOLI |
| 5691_chromosome | dsbA | *Phytobacter ursingii* | Pu-PT4e | | AAPFIK_04281 | BAC0136\|dsbA\|sp\|P0AEG4\|DSBA_ECOLI | 80.769 | 208 | 39 | 1 | 1 | 207 | 1 | 208 | 1,94E-114 | 361 | 100 | BAC0136\|dsbA\|sp\|P0AEG4\|DSBA_ECOLI |
| 5691_chromosome | dsbB | *Phytobacter ursingii* | Pu-PT4e | | AAPFIK_00848 | BAC0137\|dsbB\|sp\|P0A6M2\|DSBB_ECOLI | 81.818 | 176 | 32 | 0 | 1 | 176 | 1 | 176 | 2.84e-111 | 310 | 100 | BAC0137\|dsbB\|sp\|P0A6M2\|DSBB_ECOLI |
| 5691_chromosome | dsbC | *Phytobacter ursingii* | Pu-PT4e | | AAPFIK_03123 | BAC0138\|dsbC\|sp\|P0AEG6\|DSBC_ECOLI | 81.435 | 237 | 43 | 1 | 1 | 237 | 1 | 236 | 4,50E-134 | 413 | 100 | BAC0138\|dsbC\|sp\|P0AEG6\|DSBC_ECOLI |
| 5691_chromosome | emmdR | *Phytobacter ursingii* | Pu-PT4e | | AAPFIK_02153 | BAC0146\|emmdR\|tr\|D5CJ69\|D5CJ69_ENTC | 89.542 | 459 | 48 | 0 | 1 | 459 | 1 | 459 | 0 | 825 | 99 | BAC0146\|emmdR\|tr\|D5CJ69\|D5CJ69_ENTCC |
| 5691_chromosome | emrA | *Phytobacter ursingii* | Pu-PT4e | | AAPFIK_02899 | BAC0147\|emrA\|sp\|P27303\|EMRA_ECOLI | 83.077 | 390 | 66 | 0 | 1 | 390 | 1 | 390 | 0 | 660 | 100 | BAC0147\|emrA\|sp\|P27303\|EMRA_ECOLI |
| 5691_chromosome | emrB | *Phytobacter ursingii* | Pu-PT4e | | AAPFIK_02900 | BAC0148\|emrB\|sp\|P0AEJ0\|EMRB_ECOLI | 93.426 | 502 | 33 | 0 | 1 | 502 | 1 | 502 | 0 | 937 | 98 | BAC0148\|emrB\|sp\|P0AEJ0\|EMRB_ECOLI |
| 5691_chromosome | emrD | *Phytobacter ursingii* | Pu-PT4e | | AAPFIK_04197 | BAC0149\|emrD\|sp\|P31442\|EMRD_ECOLI | 82.234 | 394 | 69 | 1 | 1 | 394 | 1 | 393 | 0 | 569 | 95 | BAC0149\|emrD\|sp\|P31442\|EMRD_ECOLI |
| 5691_chromosome | emrR | *Phytobacter ursingii* | Pu-PT4e | | AAPFIK_02898 | BAC0559\|emrR\|sp\|P0ACR9\|MPRA_ECOLI | 90.857 | 175 | 16 | 0 | 1 | 175 | 1 | 175 | 4.55e-121 | 334 | 99 | BAC0559\|emrR\|sp\|P0ACR9\|MPRA_ECOLI |
| 5691_chromosome | fabI | *Phytobacter ursingii* | Pu-PT4e | | AAPFIK_01114 | BAC0156\|fabI\|sp\|P0AEK4\|FABI_ECOLI | 93.893 | 262 | 16 | 0 | 1 | 262 | 1 | 262 | 0 | 510 | 100 | BAC0156\|fabI\|sp\|P0AEK4\|FABI_ECOLI |
| 5691_chromosome | fieF/yiip | *Phytobacter ursingii* | Pu-PT4e | | AAPFIK_04350 | BAC0167\|fieF/yiip\|sp\|P69380\|FIEF_ECOLI | 87.671 | 292 | 36 | 0 | 1 | 292 | 1 | 292 | 0 | 516 | 99 | BAC0167\|fieF/yiip\|sp\|P69380\|FIEF_ECOLI |
| 5691_chromosome | glpF | *Phytobacter ursingii* | Pu-PT4e | | AAPFIK_03270 | BAC0181\|glpF\|sp\|P0AER0\|GLPF_ECOLI | 92.308 | 78 | 6 | 0 | 1 | 78 | 1 | 78 | 2,22E-31 | 147 | 96 | BAC0181\|glpF\|sp\|P0AER0\|GLPF_ECOLI |
| 5691_chromosome | glpF | *Phytobacter ursingii* | Pu-PT4e | | AAPFIK_04363 | BAC0181\|glpF\|sp\|P0AER0\|GLPF_ECOLI | 89.362 | 282 | 29 | 1 | 1 | 282 | 1 | 281 | 0 | 515 | 100 | BAC0181\|glpF\|sp\|P0AER0\|GLPF_ECOLI |
| 5691_chromosome | ibpA | *Phytobacter ursingii* | Pu-PT4e | | AAPFIK_04209 | BAC0194\|ibpA\|sp\|P0C054\|IBPA_ECOLI | 94.161 | 137 | 8 | 0 | 1 | 137 | 1 | 137 | 1.9e-95 | 266 | 100 | BAC0194\|ibpA\|sp\|P0C054\|IBPA_ECOLI |
| 5691_chromosome | ibpB | *Phytobacter ursingii* | Pu-PT4e | | AAPFIK_04208 | BAC0195\|ibpB\|sp\|P0C058\|IBPB_ECOLI | 80.986 | 142 | 27 | 0 | 1 | 142 | 1 | 142 | 5,01E-70 | 243 | 100 | BAC0195\|ibpB\|sp\|P0C058\|IBPB_ECOLI |
| 5691_chromosome | iclR | *Phytobacter ursingii* | Pu-PT4e | | AAPFIK_04633 | BAC0196\|iclR\|sp\|P16528\|ICLR_ECOLI | 87.226 | 274 | 35 | 0 | 1 | 274 | 1 | 274 | 0 | 495 | 99 | BAC0196\|iclR\|sp\|P16528\|ICLR_ECOLI |
| 5691_chromosome | kexD | *Phytobacter ursingii* | Pu-PT4e | | AAPFIK_01628 | BAC0492\|kexD\|tr\|A6TA71\|A6TA71_KLEP7 | 86.403 | 1037 | 141 | 0 | 1 | 1037 | 1 | 1037 | 0 | 1841 | 99 | BAC0492\|kexD\|tr\|A6TA71\|A6TA71_KLEP7 |
| 5691_chromosome | kpnE | *Phytobacter ursingii* | Pu-PT4e | | AAPFIK_01504 | BAC0476\|kpnE\|tr\|C4X7Z3\|C4X7Z3_KLEPN | 80 | 120 | 24 | 0 | 1 | 120 | 1 | 120 | 4.06e-64 | 186 | 100 | BAC0476\|kpnE\|tr\|C4X7Z3\|C4X7Z3_KLEPN |
| 5691_chromosome | kpnF | *Phytobacter ursingii* | Pu-PT4e | | AAPFIK_01503 | BAC0477\|kpnF\|tr\|C4X7Z4\|C4X7Z4_KLEPN | 82.569 | 109 | 19 | 0 | 1 | 109 | 1 | 109 | 3.55e-61 | 177 | 100 | BAC0477\|kpnF\|tr\|C4X7Z4\|C4X7Z4_KLEPN |
| 5691_chromosome | kpnO | *Phytobacter ursingii* | Pu-PT4e | | AAPFIK_02489 | BAC0529\|kpnO\|tr\|C4XBC3\|C4XBC3_KLEPN | 81.067 | 375 | 59 | 3 | 1 | 373 | 1 | 365 | 0 | 602 | 100 | BAC0529\|kpnO\|tr\|C4XBC3\|C4XBC3_KLEPN |
| 5691_chromosome | marA | *Phytobacter ursingii* | Pu-PT4e | | AAPFIK_01418 | BAC0560\|marA\|sp\|P0ACH5\|MARA_ECOLI | 92.126 | 127 | 10 | 0 | 1 | 127 | 1 | 127 | 2,63E-71 | 245 | 100 | BAC0560\|marA\|sp\|P0ACH5\|MARA_ECOLI |
| 5691_chromosome | marR | *Phytobacter ursingii* | Pu-PT4e | | AAPFIK_01417 | BAC0561\|marR\|sp\|P27245\|MARR_ECOLI | 87.5 | 144 | 18 | 0 | 11 | 154 | 1 | 144 | 5,68E-79 | 266 | 94 | BAC0561\|marR\|sp\|P27245\|MARR_ECOLI |
| 5691_chromosome | mdfA/cmr | *Phytobacter ursingii* | Pu-PT4e | | AAPFIK_00350 | BAC0208\|mdfA/cmr\|sp\|P0AEY8\|MDFA_ECO | 86.308 | 409 | 56 | 0 | 1 | 409 | 1 | 409 | 0 | 713 | 99 | BAC0208\|mdfA/cmr\|sp\|P0AEY8\|MDFA_ECOL |
| 5691_chromosome | mdtB/yegN | *Phytobacter ursingii* | Pu-PT4e | | AAPFIK_02375 | BAC0211\|mdtB/yegN\|sp\|P76398\|MDTB_ECO | 89.904 | 1040 | 105 | 0 | 1 | 1040 | 1 | 1040 | 0 | 1832 | 100 | BAC0211\|mdtB/yegN\|sp\|P76398\|MDTB_ECOL |
| 5691_chromosome | mdtC/yegO | *Phytobacter ursingii* | Pu-PT4e | | AAPFIK_02376 | BAC0212\|mdtC/yegO\|sp\|P76399\|MDTC_ECO | 89.951 | 1025 | 103 | 0 | 1 | 1025 | 1 | 1025 | 0 | 1828 | 100 | BAC0212\|mdtC/yegO\|sp\|P76399\|MDTC_ECO |
| 5691_chromosome | mdtG/yceE | *Phytobacter ursingii* | Pu-PT4e | | AAPFIK_02020 | BAC0215\|mdtG/yceE\|sp\|P25744\|MDTG_ECO | 84.328 | 402 | 60 | 1 | 2 | 403 | 5 | 403 | 0 | 660 | 98 | BAC0215\|mdtG/yceE\|sp\|P25744\|MDTG_ECO |
| 5691_chromosome | mdtK/ydhE | *Phytobacter ursingii* | Pu-PT4e | | AAPFIK_01728 | BAC0218\|mdtK/ydhE\|sp\|P37340\|MDTK_ECO | 88.84 | 457 | 51 | 0 | 1 | 457 | 1 | 457 | 0 | 810 | 100 | BAC0218\|mdtK/ydhE\|sp\|P37340\|MDTK_ECOL |
| 5691_chromosome | mgtA | *Phytobacter ursingii* | Pu-PT4e | | AAPFIK_04873 | BAC0087\|mgtA\|sp\|P0ABB8\|ATMA_ECOLI | 85.683 | 901 | 126 | 1 | 1 | 901 | 1 | 898 | 0 | 1607 | 100 | BAC0087\|mgtA\|sp\|P0ABB8\|ATMA_ECOLI |
| 5691_chromosome | mntH/yfeP | *Phytobacter ursingii* | Pu-PT4e | | AAPFIK_02630 | BAC0251\|mntH/yfeP\|sp\|P0A769\|MNTH_ECO | 89.563 | 412 | 43 | 0 | 1 | 412 | 1 | 412 | 0 | 728 | 100 | BAC0251\|mntH/yfeP\|sp\|P0A769\|MNTH_ECOL |
| 5691_chromosome | mntP/yebN | *Phytobacter ursingii* | Pu-PT4e | | AAPFIK_00743 | BAC0252\|mntP/yebN\|sp\|P76264\|MNTP_ECO | 84.409 | 186 | 29 | 0 | 1 | 186 | 1 | 186 | 3,61E-100 | 323 | 99 | BAC0252\|mntP/yebN\|sp\|P76264\|MNTP_ECO |
| 5691_chromosome | mntR | *Phytobacter ursingii* | Pu-PT4e | | AAPFIK_00304 | BAC0253\|mntR\|sp\|P0A9F1\|MNTR_ECOLI | 88.235 | 153 | 17 | 1 | 1 | 152 | 1 | 153 | 2.04e-93 | 263 | 97 | BAC0253\|mntR\|sp\|P0A9F1\|MNTR_ECOLI |
| 5691_chromosome | modA | *Phytobacter ursingii* | Pu-PT4e | | AAPFIK_00244 | BAC0609\|modA\|sp\|P37329\|MODA_ECOLI | 84.314 | 255 | 40 | 0 | 1 | 255 | 1 | 255 | 2,11E-145 | 443 | 99 | BAC0609\|modA\|sp\|P37329\|MODA_ECOLI |
| 5691_chromosome | modB | *Phytobacter ursingii* | Pu-PT4e | | AAPFIK_00245 | BAC0610\|modB\|sp\|P0AF01\|MODB_ECOLI | 92.576 | 229 | 17 | 0 | 1 | 229 | 1 | 229 | 1,09E-125 | 391 | 100 | BAC0610\|modB\|sp\|P0AF01\|MODB_ECOLI |
| 5691_chromosome | modC | *Phytobacter ursingii* | Pu-PT4e | | AAPFIK_00246 | BAC0611\|modC\|sp\|P09833\|MODC_ECOLI | 86.648 | 352 | 47 | 0 | 1 | 352 | 1 | 352 | 0 | 590 | 100 | BAC0611\|modC\|sp\|P09833\|MODC_ECOLI |
| 5691_chromosome | ncrA | *Phytobacter ursingii* | Pu-PT4e | | AAPFIK_03401 | BAC0698\|ncrA\|tr\|Q1KLR2\|Q1KLR2_SERMA | 82.407 | 432 | 76 | 0 | 1 | 432 | 1 | 432 | 0 | 718 | 100 | BAC0698\|ncrA\|tr\|Q1KLR2\|Q1KLR2_SERMA |
| 5691_chromosome | ncrC | *Phytobacter ursingii* | Pu-PT4e | | AAPFIK_03399 | BAC0265\|ncrC\|tr\|D5CKG5\|D5CKG5_ENTCC | 86.649 | 382 | 43 | 2 | 1 | 382 | 1 | 374 | 0 | 683 | 99 | BAC0265\|ncrC\|tr\|D5CKG5\|D5CKG5_ENTCC |
| 5691_chromosome | nfsA | *Phytobacter ursingii* | Pu-PT4e | | AAPFIK_00363 | BAC0540\|nfsA\|sp\|P17117\|NFSA_ECOLI | 82.083 | 240 | 43 | 0 | 1 | 240 | 1 | 240 | 1,55E-129 | 402 | 100 | BAC0540\|nfsA\|sp\|P17117\|NFSA_ECOLI |
| 5691_chromosome | nikA | *Phytobacter ursingii* | Pu-PT4e | | AAPFIK_04441 | BAC0270\|nikA\|sp\|P33590\|NIKA_ECOLI | 81.071 | 523 | 99 | 0 | 1 | 523 | 2 | 524 | 0 | 896 | 100 | BAC0270\|nikA\|sp\|P33590\|NIKA_ECOLI |
| 5691_chromosome | nikB | *Phytobacter ursingii* | Pu-PT4e | | AAPFIK_04440 | BAC0271\|nikB\|sp\|P33591\|NIKB_ECOLI | 83.758 | 314 | 51 | 0 | 1 | 314 | 1 | 314 | 0 | 548 | 100 | BAC0271\|nikB\|sp\|P33591\|NIKB_ECOLI |
| 5691_chromosome | nikC | *Phytobacter ursingii* | Pu-PT4e | | AAPFIK_04439 | BAC0272\|nikC\|sp\|P0AFA9\|NIKC_ECOLI | 84.477 | 277 | 43 | 0 | 1 | 277 | 1 | 277 | 2,11E-146 | 447 | 100 | BAC0272\|nikC\|sp\|P0AFA9\|NIKC_ECOLI |
| 5691_chromosome | nikR | *Phytobacter ursingii* | Pu-PT4e | | AAPFIK_04436 | BAC0275\|nikR\|sp\|P0A6Z6\|NIKR_ECOLI | 84.848 | 132 | 20 | 0 | 1 | 132 | 1 | 132 | 1,48E-54 | 204 | 89 | BAC0275\|nikR\|sp\|P0A6Z6\|NIKR_ECOLI |
| 5691_chromosome | nirB | *Phytobacter ursingii* | Pu-PT4e | | AAPFIK_03400 | BAC0277\|nirB\|tr\|Q6RUG2\|Q6RUG2_KLEOX | 85.393 | 89 | 13 | 0 | 1 | 89 | 1 | 89 | 6,43E-39 | 158 | 100 | BAC0277\|nirB\|tr\|Q6RUG2\|Q6RUG2_KLEOX |
| 5691_chromosome | ostA/lptD | *Phytobacter ursingii* | Pu-PT4e | | AAPFIK_05078 | BAC0296\|ostA/lptD\|sp\|P31554\|LPTD_ECOLI | 82.015 | 784 | 137 | 3 | 9 | 788 | 1 | 784 | 0 | 1363 | 99 | BAC0296\|ostA/lptD\|sp\|P31554\|LPTD_ECOLI |
| 5691_chromosome | oxyRkp | *Phytobacter ursingii* | Pu-PT4e | | AAPFIK_04394 | BAC0536\|oxyRkp\|tr\|C4WZN6\|C4WZN6_KLE | 97.705 | 305 | 7 | 0 | 1 | 305 | 1 | 305 | 0 | 611 | 100 | BAC0536\|oxyRkp\|tr\|C4WZN6\|C4WZN6_KLEP |
| 5691_chromosome | phoB | *Phytobacter ursingii* | Pu-PT4e | | AAPFIK_01883 | BAC0530\|phoB\|tr\|C4X6T6\|C4X6T6_KLEPN | 90.541 | 222 | 21 | 0 | 1 | 222 | 15 | 236 | 3,08E-135 | 415 | 99 | BAC0530\|phoB\|tr\|C4X6T6\|C4X6T6_KLEPN |

| | | | | | | | | | | | | | | | | | | |
|---|---|---|---|---|---|---|---|---|---|---|---|---|---|---|---|---|---|---|
| 5691_chromosome | phoR | *Phytobacter ursingii* | Pu-PT4e | | AAPFIK_01884 | BAC0531\|phoR\|tr\|C4X6T5\|C4X6T5_KLEPN | 81.172 | 478 | 89 | 1 | 1 | 477 | 5 | 482 | 0 | 823 | 99 | BAC0531\|phoR\|tr\|C4X6T5\|C4X6T5_KLEPN |
| 5691_chromosome | pitA | *Phytobacter ursingii* | Pu-PT4e | | AAPFIK_03879 | BAC0312\|pitA\|sp\|P0AFJ7\|PITA_ECOLI | 85.772 | 499 | 70 | 1 | 1 | 498 | 1 | 499 | 0 | 848 | 100 | BAC0312\|pitA\|sp\|P0AFJ7\|PITA_ECOLI |
| 5691_chromosome | pstA | *Phytobacter ursingii* | Pu-PT4e | | AAPFIK_04239 | BAC0315\|pstA\|sp\|P07654\|PSTA_ECOLI | 91.186 | 295 | 26 | 0 | 1 | 295 | 1 | 295 | 0 | 541 | 100 | BAC0315\|pstA\|sp\|P07654\|PSTA_ECOLI |
| 5691_chromosome | pstB | *Phytobacter ursingii* | Pu-PT4e | | AAPFIK_04238 | BAC0316\|pstB\|sp\|P0AAH0\|PSTB_ECOLI | 97.276 | 257 | 7 | 0 | 1 | 257 | 1 | 257 | 0 | 526 | 100 | BAC0316\|pstB\|sp\|P0AAH0\|PSTB_ECOLI |
| 5691_chromosome | pstC | *Phytobacter ursingii* | Pu-PT4e | | AAPFIK_04240 | BAC0317\|pstC\|sp\|P0AGH8\|PSTC_ECOLI | 94.671 | 319 | 17 | 0 | 1 | 319 | 1 | 319 | 0 | 593 | 100 | BAC0317\|pstC\|sp\|P0AGH8\|PSTC_ECOLI |
| 5691_chromosome | pstS | *Phytobacter ursingii* | Pu-PT4e | | AAPFIK_04241 | BAC0318\|pstS\|sp\|P0AG82\|PSTS_ECOLI | 87.861 | 346 | 42 | 0 | 1 | 346 | 1 | 346 | 0 | 602 | 100 | BAC0318\|pstS\|sp\|P0AG82\|PSTS_ECOLI |
| 5691_chromosome | rcnR/yohL | *Phytobacter ursingii* | Pu-PT4e | | AAPFIK_02766 | BAC0332\|rcnR/yohL\|sp\|P64530\|RCNR_ECO | 87.778 | 90 | 11 | 0 | 1 | 90 | 1 | 90 | 2,35E-39 | 161 | 100 | BAC0332\|rcnR/yohL\|sp\|P64530\|RCNR_ECOL |
| 5691_chromosome | robA | *Phytobacter ursingii* | Pu-PT4e | | AAPFIK_05015 | BAC0334\|robA\|sp\|P0ACI0\|ROB_ECOLI | 82.007 | 289 | 52 | 0 | 1 | 289 | 1 | 289 | 0 | 498 | 100 | BAC0334\|robA\|sp\|P0ACI0\|ROB_ECOLI |
| 5691_chromosome | rpoS | *Phytobacter ursingii* | Pu-PT4e | | AAPFIK_02982 | BAC0335\|rpoS\|sp\|P35540\|RPOS_SHIFL | 98.788 | 330 | 4 | 0 | 1 | 330 | 1 | 330 | 0 | 652 | 100 | BAC0335\|rpoS\|sp\|P35540\|RPOS_SHIFL |
| 5691_chromosome | smdA | *Phytobacter ursingii* | Pu-PT4e | | AAPFIK_05476 | BAC0353\|smdA\|tr\|A7VN01\|A7VN01_SERMA | 81.431 | 587 | 109 | 0 | 1 | 587 | 1 | 587 | 0 | 954 | 100 | BAC0353\|smdA\|tr\|A7VN01\|A7VN01_SERMA |
| 5691_chromosome | sodA | *Phytobacter ursingii* | Pu-PT4e | | AAPFIK_04343 | BAC0368\|sodA\|sp\|P00448\|SODM_ECOLI | 97.087 | 206 | 6 | 0 | 1 | 206 | 1 | 206 | 1,32E-136 | 417 | 100 | BAC0368\|sodA\|sp\|P00448\|SODM_ECOLI |
| 5691_chromosome | sodB | *Phytobacter ursingii* | Pu-PT4e | | AAPFIK_01716 | BAC0707\|sodB\|sp\|P0AGD3\|SODF_ECOLI | 90.674 | 193 | 18 | 0 | 1 | 193 | 1 | 193 | 4.61e-133 | 366 | 100 | BAC0707\|sodB\|sp\|P0AGD3\|SODF_ECOLI |
| 5691_chromosome | soxR | *Phytobacter ursingii* | Pu-PT4e | | AAPFIK_04701 | BAC0370\|soxR\|sp\|P0ACS2\|SOXR_ECOLI | 90.132 | 152 | 15 | 0 | 1 | 152 | 1 | 152 | 3.24e-102 | 285 | 100 | BAC0370\|soxR\|sp\|P0ACS2\|SOXR_ECOLI |
| 5691_chromosome | soxS | *Phytobacter ursingii* | Pu-PT4e | | AAPFIK_04700 | BAC0371\|soxS\|sp\|P0A9E2\|SOXS_ECOLI | 90.476 | 105 | 10 | 0 | 1 | 105 | 1 | 105 | 4.9e-69 | 197 | 98 | BAC0371\|soxS\|sp\|P0A9E2\|SOXS_ECOLI |
| 5691_chromosome | sugE | *Phytobacter ursingii* | Pu-PT4e | | AAPFIK_04758 | BAC0378\|sugE\|sp\|P69937\|SUGE_ECOLI | 87.5 | 104 | 13 | 0 | 1 | 104 | 1 | 104 | 2.53e-59 | 172 | 99 | BAC0378\|sugE\|sp\|P69937\|SUGE_ECOLI |
| 5691_chromosome | tolC | *Phytobacter ursingii* | Pu-PT4e | | AAPFIK_03352 | BAC0393\|tolC\|sp\|P02930\|TOLC_ECOLI | 86.777 | 484 | 60 | 2 | 1 | 480 | 1 | 484 | 0 | 823 | 99 | BAC0393\|tolC\|sp\|P02930\|TOLC_ECOLI |
| 5691_chromosome | ychH | *Phytobacter ursingii* | Pu-PT4e | | AAPFIK_00999 | BAC0434\|ychH\|sp\|P0AB49\|YCHH_ECOLI | 86.957 | 92 | 11 | 1 | 1 | 91 | 1 | 92 | 1,89E-30 | 139 | 100 | BAC0434\|ychH\|sp\|P0AB49\|YCHH_ECOLI |
| 5691_chromosome | yieF | *Phytobacter ursingii* | Pu-PT4e | | AAPFIK_04232 | BAC0541\|yieF\|sp\|P0AGE6\|YIEF_ECOLI | 83.422 | 187 | 31 | 0 | 1 | 187 | 1 | 187 | 8,88E-103 | 327 | 99 | BAC0541\|yieF\|sp\|P0AGE6\|YIEF_ECOLI |
| 5691_chromosome | zntR/yhdM | *Phytobacter ursingii* | Pu-PT4e | | AAPFIK_03685 | BAC0462\|zntR/yhdM\|sp\|P0ACS5\|ZNTR_ECO | 86.429 | 140 | 19 | 0 | 1 | 140 | 1 | 140 | 8.27e-91 | 255 | 99 | BAC0462\|zntR/yhdM\|sp\|P0ACS5\|ZNTR_ECO |
| 5691_chromosome | znuB/yebI | *Phytobacter ursingii* | Pu-PT4e | | AAPFIK_00699 | BAC0464\|znuB/yebI\|sp\|P39832\|ZNUB_ECOL | 92.337 | 261 | 20 | 0 | 1 | 261 | 1 | 261 | 7,69E-158 | 475 | 100 | BAC0464\|znuB/yebI\|sp\|P39832\|ZNUB_ECOL |
| 5691_chromosome | znuC/yebM | *Phytobacter ursingii* | Pu-PT4e | | AAPFIK_00700 | BAC0465\|znuC/yebM\|sp\|P0A9X1\|ZNUC_EC | 88 | 250 | 30 | 0 | 1 | 250 | 1 | 250 | 6,78E-149 | 449 | 99 | BAC0465\|znuC/yebM\|sp\|P0A9X1\|ZNUC_ECO |
| 5691_chromosome | zraR/hydH | *Phytobacter ursingii* | Pu-PT4e | | AAPFIK_04618 | BAC0467\|zraR/hydH\|sp\|P14375\|ZRAR_ECO | 82.432 | 444 | 74 | 2 | 1 | 443 | 1 | 441 | 0 | 736 | 100 | BAC0467\|zraR/hydH\|sp\|P14375\|ZRAR_ECOL |
| 5691_chromosome | zupT/ygiE | *Phytobacter ursingii* | Pu-PT4e | | AAPFIK_03356 | BAC0469\|zupT/ygiE\|sp\|P0A8H3\|ZUPT_ECO | 88.803 | 259 | 27 | 1 | 1 | 259 | 1 | 257 | 1,59E-140 | 431 | 100 | BAC0469\|zupT/ygiE\|sp\|P0A8H3\|ZUPT_ECOL |
| 5691_chromosome | zur/yjbK | *Phytobacter ursingii* | Pu-PT4e | | AAPFIK_04683 | BAC0470\|zur/yjbK\|sp\|P0AC51\|ZUR_ECOLI | 88.304 | 171 | 20 | 0 | 1 | 171 | 1 | 171 | 1.9e-114 | 317 | 100 | BAC0470\|zur/yjbK\|sp\|P0AC51\|ZUR_ECOLI |
| 5691_plasmid_1 | fecA | *Phytobacter ursingii* | Pu-PT4e | 11 | LHCCAA_0142 | sp\|P13036\|FECA_ECOLI | 98.837 | 774 | 9 | 0 | 1 | 774 | 1 | 774 | 0 | 1577 | 100 | sp\|P13036\|FECA_ECOLI |
| 5691_plasmid_1 | fecB | *Phytobacter ursingii* | Pu-PT4e | 11 | LHCCAA_0143 | sp\|P15028\|FECB_ECOLI | 95.333 | 300 | 14 | 0 | 1 | 300 | 1 | 300 | 0 | 581 | 100 | sp\|P15028\|FECB_ECOLI |
| 5691_plasmid_1 | fecC | *Phytobacter ursingii* | Pu-PT4e | 11 | LHCCAA_0144 | sp\|P15030\|FECC_ECOLI | 96.687 | 332 | 11 | 0 | 1 | 332 | 1 | 332 | 0 | 624 | 100 | sp\|P15030\|FECC_ECOLI |
| 5691_plasmid_1 | fecD | *Phytobacter ursingii* | Pu-PT4e | 11 | LHCCAA_0145 | BAC0163\|fecD\|sp\|P15029\|FECD_ECOLI | 91.509 | 318 | 27 | 0 | 1 | 318 | 1 | 318 | 0 | 540 | 100 | BAC0163\|fecD\|sp\|P15029\|FECD_ECOLI |
| 5691_plasmid_1 | fecE | *Phytobacter ursingii* | Pu-PT4e | 11 | LHCCAA_0146 | tr\|A0ABT5CZL2\|A0ABT5CZL2_9ENTR | 100 | 255 | 0 | 0 | 1 | 255 | 1 | 255 | 0 | 519 | 100 | tr\|A0ABT5CZL2\|A0ABT5CZL2_9ENTR |
| 5691_plasmid_1 | fecI | *Phytobacter ursingii* | Pu-PT4e | 11 | LHCCAA_0140 | sp\|P23484\|FECI_ECOLI | 97.11 | 173 | 5 | 0 | 1 | 173 | 1 | 173 | 2.8e-125 | 345 | 100 | sp\|P23484\|FECI_ECOLI |
| 5691_plasmid_1 | fecR | *Phytobacter ursingii* | Pu-PT4e | 11 | LHCCAA_0141 | sp\|P23485\|FECR_ECOLI | 98.423 | 317 | 5 | 0 | 1 | 317 | 1 | 317 | 0 | 633 | 100 | sp\|P23485\|FECR_ECOLI |
| 5691_plasmid_1 | merA | *Phytobacter ursingii* | Pu-PT4e | 11 | LHCCAA_0023 | sp\|P08332\|MERA_SHIFL | 99.645 | 564 | 2 | 0 | 1 | 564 | 1 | 564 | 0 | 1135 | 100 | sp\|P08332\|MERA_SHIFL |
| 5691_plasmid_1 | merA | *Phytobacter ursingii* | Pu-PT4e | 11 | LHCCAA_0304 | sp\|P94702\|MERA_ENTAG | 99.643 | 561 | 2 | 0 | 1 | 561 | 1 | 561 | 0 | 1133 | 100 | sp\|P94702\|MERA_ENTAG |
| 5691_plasmid_1 | merC | *Phytobacter ursingii* | Pu-PT4e | 11 | LHCCAA_0022 | sp\|Q50919\|MERC_SHIFL | 100 | 140 | 0 | 0 | 1 | 140 | 1 | 140 | 1,47E-83 | 277 | 100 | sp\|Q50919\|MERC_SHIFL |
| 5691_plasmid_1 | merC | *Phytobacter ursingii* | Pu-PT4e | 11 | LHCCAA_0303 | BAC0664\|merC\|tr\|O66048\|O66048_PSEST | 80.142 | 141 | 28 | 0 | 1 | 141 | 1 | 141 | 2,01E-63 | 226 | 100 | BAC0664\|merC\|tr\|O66048\|O66048_PSEST |
| 5691_plasmid_1 | merD | *Phytobacter ursingii* | Pu-PT4e | 11 | LHCCAA_0024 | sp\|P20102\|MERD_SHIFL | 99.167 | 120 | 1 | 0 | 1 | 120 | 1 | 120 | 1.89e-82 | 232 | 100 | sp\|P20102\|MERD_SHIFL |
| 5691_plasmid_1 | merD | *Phytobacter ursingii* | Pu-PT4e | 11 | LHCCAA_0305 | sp\|P0A2Q7\|MERD_ENTAG | 100 | 121 | 0 | 0 | 1 | 121 | 1 | 121 | 1.72e-83 | 235 | 100 | sp\|P0A2Q7\|MERD_ENTAG |
| 5691_plasmid_1 | merE | *Phytobacter ursingii* | Pu-PT4e | 11 | LHCCAA_0025 | sp\|Q7AKA4\|MERE_SHIFL | 100 | 78 | 0 | 0 | 1 | 78 | 1 | 78 | 6.93e-53 | 154 | 100 | sp\|Q7AKA4\|MERE_SHIFL |
| 5691_plasmid_1 | merE | *Phytobacter ursingii* | Pu-PT4e | 11 | LHCCAA_0306 | BAC0672\|merE\|tr\|Q79BE4\|Q79BE4_PSEST | 96.154 | 78 | 3 | 0 | 1 | 78 | 1 | 78 | 2,00E-51 | 150 | 100 | BAC0672\|merE\|tr\|Q79BE4\|Q79BE4_PSEST |
| 5691_plasmid_1 | merP | *Phytobacter ursingii* | Pu-PT4e | 11 | LHCCAA_0021 | sp\|P04129\|MERP_SHIFL | 100 | 91 | 0 | 0 | 1 | 91 | 1 | 91 | 1.16e-61 | 177 | 100 | sp\|P04129\|MERP_SHIFL |
| 5691_plasmid_1 | merP | *Phytobacter ursingii* | Pu-PT4e | 11 | LHCCAA_0302 | sp\|P0A218\|MERP_ENTCL | 100 | 91 | 0 | 0 | 1 | 91 | 1 | 91 | 9,90E-49 | 182 | 100 | sp\|P0A218\|MERP_ENTCL |
| 5691_plasmid_1 | merR | *Phytobacter ursingii* | Pu-PT4e | 11 | LHCCAA_0019 | sp\|P0A2Q9\|MERR_SHIFL | 100 | 144 | 0 | 0 | 1 | 144 | 1 | 144 | 2,18E-90 | 295 | 100 | sp\|P0A2Q9\|MERR_SHIFL |
| 5691_plasmid_1 | merR | *Phytobacter ursingii* | Pu-PT4e | 11 | LHCCAA_0300 | BAC0689\|merR\|tr\|Q934S8\|Q934S8_THIFE | 88.742 | 151 | 17 | 0 | 1 | 151 | 1 | 151 | 1.76e-98 | 275 | 100 | BAC0689\|merR\|tr\|Q934S8\|Q934S8_THIFE |
| 5691_plasmid_1 | merT | *Phytobacter ursingii* | Pu-PT4e | 11 | LHCCAA_0020 | BAC0693\|merT\|tr\|Q79F00\|Q79F00_9PSED | 100 | 116 | 0 | 0 | 1 | 116 | 1 | 116 | 1.86e-80 | 227 | 100 | BAC0693\|merT\|tr\|Q79F00\|Q79F00_9PSED |
| 5691_plasmid_1 | merT | *Phytobacter ursingii* | Pu-PT4e | 11 | LHCCAA_0301 | sp\|P94700\|MERT_ENTAG | 100 | 126 | 0 | 0 | 1 | 126 | 1 | 126 | 2,49E-73 | 250 | 100 | sp\|P94700\|MERT_ENTAG |
| 5691_plasmid_1 | pcoA | *Phytobacter ursingii* | Pu-PT4e | 11 | LHCCAA_0227 | BAC0303\|pcoA\|sp\|Q47452\|PCOA_ECOLX | 100 | 605 | 0 | 0 | 1 | 605 | 1 | 605 | 0 | 1255 | 100 | BAC0303\|pcoA\|sp\|Q47452\|PCOA_ECOLX |
| 5691_plasmid_1 | pcoB | *Phytobacter ursingii* | Pu-PT4e | 11 | LHCCAA_0226 | BAC0304\|pcoB\|sp\|Q47453\|PCOB_ECOLX | 99.662 | 296 | 1 | 0 | 3 | 298 | 1 | 296 | 0 | 608 | 99 | BAC0304\|pcoB\|sp\|Q47453\|PCOB_ECOLX |
| 5691_plasmid_1 | pcoC | *Phytobacter ursingii* | Pu-PT4e | 11 | LHCCAA_0225 | BAC0305\|pcoC\|sp\|Q47454\|PCOC_ECOLX | 100 | 126 | 0 | 0 | 1 | 126 | 1 | 126 | 1,04E-75 | 256 | 100 | BAC0305\|pcoC\|sp\|Q47454\|PCOC_ECOLX |
| 5691_plasmid_1 | pcoD | *Phytobacter ursingii* | Pu-PT4e | 11 | LHCCAA_0224 | BAC0306\|pcoD\|sp\|Q47455\|PCOD_ECOLX | 100 | 309 | 0 | 0 | 1 | 309 | 1 | 309 | 0 | 612 | 100 | BAC0306\|pcoD\|sp\|Q47455\|PCOD_ECOLX |
| 5691_plasmid_1 | pcoE | *Phytobacter ursingii* | Pu-PT4e | 11 | LHCCAA_0221 | BAC0307\|pcoE\|sp\|Q47459\|PCOE_ECOLX | 90.972 | 144 | 13 | 0 | 1 | 144 | 1 | 144 | 1.94e-83 | 237 | 100 | BAC0307\|pcoE\|sp\|Q47459\|PCOE_ECOLX |
| 5691_plasmid_1 | pcoR | *Phytobacter ursingii* | Pu-PT4e | 11 | LHCCAA_0223 | BAC0308\|pcoR\|sp\|Q47456\|PCOR_ECOLX | 100 | 226 | 0 | 0 | 1 | 226 | 1 | 226 | 6,75E-153 | 457 | 100 | BAC0308\|pcoR\|sp\|Q47456\|PCOR_ECOLX |
| 5691_plasmid_1 | pcoS | *Phytobacter ursingii* | Pu-PT4e | 11 | LHCCAA_0222 | BAC0309\|pcoS\|sp\|Q47457\|PCOS_ECOLX | 98.712 | 466 | 6 | 0 | 1 | 466 | 1 | 466 | 0 | 945 | 100 | BAC0309\|pcoS\|sp\|Q47457\|PCOS_ECOLX |
| 5691_plasmid_1 | silA | *Phytobacter ursingii* | Pu-PT4e | 11 | LHCCAA_0234 | BAC0341\|silA\|sp\|Q9ZHC9\|SILA_SALTM | 99.141 | 1048 | 9 | 0 | 1 | 1048 | 1 | 1048 | 0 | 2103 | 100 | BAC0341\|silA\|sp\|Q9ZHC9\|SILA_SALTM |
| 5691_plasmid_1 | silB | *Phytobacter ursingii* | Pu-PT4e | 11 | LHCCAA_0235 | BAC0342\|silB\|sp\|Q9ZHD0\|SILB_SALTM | 95.814 | 430 | 18 | 0 | 1 | 430 | 1 | 430 | 0 | 855 | 100 | BAC0342\|silB\|sp\|Q9ZHD0\|SILB_SALTM |
| 5691_plasmid_1 | silC | *Phytobacter ursingii* | Pu-PT4e | 11 | LHCCAA_0237 | BAC0343\|silC\|sp\|Q9ZHD2\|SILC_SALTM | 96.746 | 461 | 15 | 0 | 1 | 461 | 1 | 461 | 0 | 908 | 100 | BAC0343\|silC\|sp\|Q9ZHD2\|SILC_SALTM |
| 5691_plasmid_1 | silE | *Phytobacter ursingii* | Pu-PT4e | 11 | LHCCAA_0240 | BAC0344\|silE\|sp\|Q9Z4N3\|SILE_SALTM | 86.014 | 143 | 20 | 0 | 1 | 143 | 1 | 143 | 3,92E-72 | 248 | 100 | BAC0344\|silE\|sp\|Q9Z4N3\|SILE_SALTM |
| 5691_plasmid_1 | silF | *Phytobacter ursingii* | Pu-PT4e | 11 | LHCCAA_0236 | tr\|R4WBT7\|R4WBT7_KLEPN | 97.436 | 117 | 3 | 0 | 1 | 117 | 1 | 117 | 1.37e-82 | 232 | 100 | tr\|R4WBT7\|R4WBT7_KLEPN |
| 5691_plasmid_1 | silP | *Phytobacter ursingii* | Pu-PT4e | 11 | LHCCAA_0232 | BAC0346\|silP\|sp\|Q9ZHC7\|SILP_SALTM | 98.403 | 814 | 12 | 1 | 1 | 813 | 11 | 824 | 0 | 1629 | 100 | BAC0346\|silP\|sp\|Q9ZHC7\|SILP_SALTM |
| 5691_plasmid_1 | silR | *Phytobacter ursingii* | Pu-PT4e | 11 | LHCCAA_0238 | BAC0347\|silR\|sp\|Q9ZHD3\|SILR_SALTM | 92.982 | 228 | 14 | 2 | 1 | 226 | 1 | 228 | 1,07E-136 | 419 | 100 | BAC0347\|silR\|sp\|Q9ZHD3\|SILR_SALTM |
| 5691_plasmid_1 | silS | *Phytobacter ursingii* | Pu-PT4e | 11 | LHCCAA_0239 | BAC0348\|silS\|sp\|Q9ZHD4\|SILS_SALTM | 91.498 | 494 | 38 | 3 | 1 | 490 | 1 | 494 | 0 | 907 | 99 | BAC0348\|silS\|sp\|Q9ZHD4\|SILS_SALTM |
| 5901_chromosome | acrA | *Phytobacter ursingii* | Pu-PT4h | | CKBOMC_04333 | BAC0005\|acrA\|sp\|P0AE06\|ACRA_ECOLI | 84.962 | 399 | 58 | 1 | 1 | 399 | 1 | 397 | 0 | 650 | 100 | BAC0005\|acrA\|sp\|P0AE06\|ACRA_ECOLI |
| 5901_chromosome | acrB | *Phytobacter ursingii* | Pu-PT4h | | CKBOMC_04334 | BAC0006\|acrB\|sp\|P31224\|ACRB_ECOLI | 89.514 | 1049 | 110 | 0 | 1 | 1049 | 1 | 1049 | 0 | 1915 | 100 | BAC0006\|acrB\|sp\|P31224\|ACRB_ECOLI |
| 5901_chromosome | acrD | *Phytobacter ursingii* | Pu-PT4h | | CKBOMC_01552 | BAC0563\|acrD\|tr\|Q8ZN77\|Q8ZN77_SALTY | 90.628 | 1035 | 97 | 0 | 1 | 1035 | 1 | 1035 | 0 | 1942 | 99 | BAC0563\|acrD\|tr\|Q8ZN77\|Q8ZN77_SALTY |
| 5901_chromosome | actP/yjcG | *Phytobacter ursingii* | Pu-PT4h | | CKBOMC_05125 | BAC0564\|actP/yjcG\|sp\|P32705\|ACTP_ECOL | 91.075 | 549 | 49 | 0 | 1 | 549 | 1 | 549 | 0 | 1011 | 100 | BAC0564\|actP/yjcG\|sp\|P32705\|ACTP_ECOLI |
| 5901_chromosome | arsA | *Phytobacter ursingii* | Pu-PT4h | | CKBOMC_01863 | BAC0030\|arsA\|sp\|P52145\|ARSA2_ECOLX | 99.142 | 583 | 5 | 0 | 1 | 583 | 1 | 583 | 0 | 1181 | 100 | BAC0030\|arsA\|sp\|P52145\|ARSA2_ECOLX |
| 5901_chromosome | arsA | *Phytobacter ursingii* | Pu-PT4h | | CKBOMC_02837 | BAC0030\|arsA\|sp\|P52145\|ARSA2_ECOLX | 99.142 | 583 | 5 | 0 | 1 | 583 | 1 | 583 | 0 | 1181 | 100 | BAC0030\|arsA\|sp\|P52145\|ARSA2_ECOLX |
| 5901_chromosome | arsB | *Phytobacter ursingii* | Pu-PT4h | | CKBOMC_01862 | BAC0576\|arsB\|sp\|P52146\|ARSB2_ECOLX | 99.534 | 429 | 2 | 0 | 1 | 429 | 1 | 429 | 0 | 822 | 100 | BAC0576\|arsB\|sp\|P52146\|ARSB2_ECOLX |
| 5901_chromosome | arsB | *Phytobacter ursingii* | Pu-PT4h | | CKBOMC_02838 | BAC0576\|arsB\|sp\|P52146\|ARSB2_ECOLX | 99.534 | 429 | 2 | 0 | 1 | 429 | 1 | 429 | 0 | 822 | 100 | BAC0576\|arsB\|sp\|P52146\|ARSB2_ECOLX |
| 5901_chromosome | arsC | *Phytobacter ursingii* | Pu-PT4h | | CKBOMC_01861 | BAC0583\|arsC\|sp\|P52147\|ARSC2_ECOLX | 99.291 | 141 | 1 | 0 | 1 | 141 | 1 | 141 | 1.43e-102 | 285 | 100 | BAC0583\|arsC\|sp\|P52147\|ARSC2_ECOLX |
| 5901_chromosome | arsC | *Phytobacter ursingii* | Pu-PT4h | | CKBOMC_02839 | BAC0583\|arsC\|sp\|P52147\|ARSC2_ECOLX | 99.291 | 141 | 1 | 0 | 1 | 141 | 1 | 141 | 1.43e-102 | 285 | 100 | BAC0583\|arsC\|sp\|P52147\|ARSC2_ECOLX |
| 5901_chromosome | arsD | *Phytobacter ursingii* | Pu-PT4h | | CKBOMC_01864 | BAC0587\|arsD\|sp\|P52148\|ARSD2_ECOLX | 98.333 | 120 | 2 | 0 | 1 | 120 | 1 | 120 | 1,76E-71 | 245 | 100 | BAC0587\|arsD\|sp\|P52148\|ARSD2_ECOLX |
| 5901_chromosome | arsD | *Phytobacter ursingii* | Pu-PT4h | | CKBOMC_02836 | BAC0587\|arsD\|sp\|P52148\|ARSD2_ECOLX | 98.333 | 120 | 2 | 0 | 1 | 120 | 1 | 120 | 1,76E-71 | 245 | 100 | BAC0587\|arsD\|sp\|P52148\|ARSD2_ECOLX |
| 5901_chromosome | arsR | *Phytobacter ursingii* | Pu-PT4h | | CKBOMC_01865 | BAC0591\|arsR\|sp\|P52144\|ARSR2_ECOLX | 100 | 117 | 0 | 0 | 1 | 117 | 1 | 117 | 2.09e-84 | 237 | 100 | BAC0591\|arsR\|sp\|P52144\|ARSR2_ECOLX |
| 5901_chromosome | arsR | *Phytobacter ursingii* | Pu-PT4h | | CKBOMC_02835 | BAC0591\|arsR\|sp\|P52144\|ARSR2_ECOLX | 100 | 117 | 0 | 0 | 1 | 117 | 1 | 117 | 2.09e-84 | 237 | 100 | BAC0591\|arsR\|sp\|P52144\|ARSR2_ECOLX |
| 5901_chromosome | baeR | *Phytobacter ursingii* | Pu-PT4h | | CKBOMC_01842 | BAC0039\|baeR\|sp\|P69228\|BAER_ECOLI | 93.333 | 240 | 16 | 0 | 1 | 240 | 1 | 240 | 1,82E-151 | 457 | 100 | BAC0039\|baeR\|sp\|P69228\|BAER_ECOLI |
| 5901_chromosome | bcr | *Phytobacter ursingii* | Pu-PT4h | | CKBOMC_01752 | BAC0041\|bcr\|sp\|P28246\|BCR_ECOLI | 86.364 | 396 | 54 | 0 | 1 | 396 | 1 | 396 | 0 | 663 | 99 | BAC0041\|bcr\|sp\|P28246\|BCR_ECOLI |
| 5901_chromosome | bhsA/ycfR/com | *Phytobacter ursingii* | Pu-PT4h | | CKBOMC_02274 | BAC0049\|bhsA/ycfR/comC\|sp\|P0AB40\|BHSA | 81.176 | 85 | 16 | 0 | 1 | 85 | 1 | 85 | 8.06e-48 | 142 | 100 | BAC0049\|bhsA/ycfR/comC\|sp\|P0AB40\|BHSA_ |
| 5901_chromosome | copA | *Phytobacter ursingii* | Pu-PT4h | | CKBOMC_04311 | BAC0725\|copA\|sp\|Q59385\|COPA_ECOLI | 84.892 | 834 | 125 | 1 | 1 | 833 | 1 | 834 | 0 | 1397 | 100 | BAC0725\|copA\|sp\|Q59385\|COPA_ECOLI |
| 5901_chromosome | corA | *Phytobacter ursingii* | Pu-PT4h | | CKBOMC_05298 | BAC0641\|corA\|sp\|P0A2R8\|CORA_SALTY | 95.253 | 316 | 15 | 0 | 1 | 316 | 1 | 316 | 0 | 616 | 100 | BAC0641\|corA\|sp\|P0A2R8\|CORA_SALTY |
| 5901_chromosome | corC | *Phytobacter ursingii* | Pu-PT4h | | CKBOMC_04003 | BAC0088\|corC\|sp\|P0A2L3\|CORC_SALTY | 94.178 | 292 | 16 | 1 | 1 | 291 | 1 | 292 | 0 | 529 | 100 | BAC0088\|corC\|sp\|P0A2L3\|CORC_SALTY |
| 5901_chromosome | corD | *Phytobacter ursingii* | Pu-PT4h | | CKBOMC_04762 | BAC0644\|corD\|sp\|Q56017\|APAG_SALTY | 85.6 | 125 | 18 | 0 | 1 | 125 | 1 | 125 | 1,25E-61 | 221 | 100 | BAC0644\|corD\|sp\|Q56017\|APAG_SALTY |
| 5901_chromosome | cpxA | *Phytobacter ursingii* | Pu-PT4h | | CKBOMC_05417 | BAC0532\|cpxA\|tr\|C4WZK5\|C4WZK5_KLEPN | 94.092 | 457 | 27 | 0 | 1 | 457 | 1 | 457 | 0 | 817 | 100 | BAC0532\|cpxA\|tr\|C4WZK5\|C4WZK5_KLEPN |
| 5901_chromosome | cpxR | *Phytobacter ursingii* | Pu-PT4h | | CKBOMC_05416 | BAC0533\|cpxR\|tr\|C4WZK6\|C4WZK6_KLEPN | 96.121 | 232 | 9 | 0 | 1 | 232 | 1 | 232 | 4.62e-155 | 425 | 100 | BAC0533\|cpxR\|tr\|C4WZK6\|C4WZK6_KLEPN |
| 5901_chromosome | cueR/ybbI | *Phytobacter ursingii* | Pu-PT4h | | CKBOMC_04310 | BAC0105\|cueR/ybbI\|sp\|P0A9G4\|CUER_ECO | 84.328 | 134 | 21 | 0 | 1 | 134 | 1 | 134 | 1.43e-85 | 241 | 96 | BAC0105\|cueR/ybbI\|sp\|P0A9G4\|CUER_ECOL |
| 5901_chromosome | cutE/lnt | *Phytobacter ursingii* | Pu-PT4h | | CKBOMC_04004 | BAC0115\|cutE/lnt\|sp\|P23930\|LNT_ECOLI | 83.953 | 511 | 82 | 0 | 1 | 511 | 1 | 511 | 0 | 886 | 99 | BAC0115\|cutE/lnt\|sp\|P23930\|LNT_ECOLI |
| 5901_chromosome | dsbA | *Phytobacter ursingii* | Pu-PT4h | | CKBOMC_05482 | BAC0136\|dsbA\|sp\|P0AEG4\|DSBA_ECOLI | 81.25 | 208 | 38 | 1 | 1 | 207 | 1 | 208 | 5.45e-131 | 362 | 100 | BAC0136\|dsbA\|sp\|P0AEG4\|DSBA_ECOLI |
| 5901_chromosome | dsbB | *Phytobacter ursingii* | Pu-PT4h | | CKBOMC_03366 | BAC0137\|dsbB\|sp\|P0A6M2\|DSBB_ECOLI | 81.818 | 176 | 32 | 0 | 1 | 176 | 1 | 176 | 2.84e-111 | 310 | 100 | BAC0137\|dsbB\|sp\|P0A6M2\|DSBB_ECOLI |
| 5901_chromosome | dsbC | *Phytobacter ursingii* | Pu-PT4h | | CKBOMC_01072 | BAC0138\|dsbC\|sp\|P0AEG6\|DSBC_ECOLI | 81.435 | 237 | 43 | 1 | 1 | 237 | 1 | 236 | 4,50E-134 | 413 | 100 | BAC0138\|dsbC\|sp\|P0AEG6\|DSBC_ECOLI |
| 5901_chromosome | emmdR | *Phytobacter ursingii* | Pu-PT4h | | CKBOMC_02076 | BAC0146\|emmdR\|tr\|D5CJ69\|D5CJ69_ENTC | 89.542 | 459 | 48 | 0 | 1 | 459 | 1 | 459 | 0 | 825 | 99 | BAC0146\|emmdR\|tr\|D5CJ69\|D5CJ69_ENTCC |
| 5901_chromosome | emrA | *Phytobacter ursingii* | Pu-PT4h | | CKBOMC_01296 | BAC0147\|emrA\|sp\|P27303\|EMRA_ECOLI | 83.077 | 390 | 66 | 0 | 1 | 390 | 1 | 390 | 0 | 660 | 100 | BAC0147\|emrA\|sp\|P27303\|EMRA_ECOLI |
| 5901_chromosome | emrB | *Phytobacter ursingii* | Pu-PT4h | | CKBOMC_01295 | BAC0148\|emrB\|sp\|P0AEJ0\|EMRB_ECOLI | 93.426 | 502 | 33 | 0 | 1 | 502 | 1 | 502 | 0 | 937 | 98 | BAC0148\|emrB\|sp\|P0AEJ0\|EMRB_ECOLI |

| | | | | | | | | | | | | | | | | | | |
|---|---|---|---|---|---|---|---|---|---|---|---|---|---|---|---|---|---|---|
| 5901_chromosome | emrD | *Phytobacter ursingii* | Pu-PT4h | | CKBOMC_00030 | BAC0149\|emrD\|sp\|P31442\|EMRD_ECOLI | 82.234 | 394 | 69 | 1 | 1 | 394 | 1 | 393 | 0 | 569 | 95 | BAC0149\|emrD\|sp\|P31442\|EMRD_ECOLI |
| 5901_chromosome | emrR | *Phytobacter ursingii* | Pu-PT4h | | CKBOMC_01297 | BAC0559\|emrR\|sp\|P0ACR9\|MPRA_ECOLI | 90.857 | 175 | 16 | 0 | 1 | 175 | 1 | 175 | 4.55e-121 | 334 | 99 | BAC0559\|emrR\|sp\|P0ACR9\|MPRA_ECOLI |
| 5901_chromosome | fabI | *Phytobacter ursingii* | Pu-PT4h | | CKBOMC_03105 | BAC0156\|fabI\|sp\|P0AEK4\|FABI_ECOLI | 93.893 | 262 | 16 | 0 | 1 | 262 | 1 | 262 | 0 | 510 | 100 | BAC0156\|fabI\|sp\|P0AEK4\|FABI_ECOLI |
| 5901_chromosome | fieF/yiip | *Phytobacter ursingii* | Pu-PT4h | | CKBOMC_05414 | BAC0167\|fieF/yiip\|sp\|P69380\|FIEF_ECOLI | 87.671 | 292 | 36 | 0 | 1 | 292 | 1 | 292 | 0 | 516 | 99 | BAC0167\|fieF/yiip\|sp\|P69380\|FIEF_ECOLI |
| 5901_chromosome | glpF | *Phytobacter ursingii* | Pu-PT4h | | CKBOMC_00931 | BAC0181\|glpF\|sp\|P0AER0\|GLPF_ECOLI | 92.308 | 78 | 6 | 0 | 1 | 78 | 1 | 78 | 2,22E-31 | 147 | 96 | BAC0181\|glpF\|sp\|P0AER0\|GLPF_ECOLI |
| 5901_chromosome | glpF | *Phytobacter ursingii* | Pu-PT4h | | CKBOMC_05401 | BAC0181\|glpF\|sp\|P0AER0\|GLPF_ECOLI | 89.362 | 282 | 29 | 1 | 1 | 282 | 1 | 281 | 0 | 515 | 100 | BAC0181\|glpF\|sp\|P0AER0\|GLPF_ECOLI |
| 5901_chromosome | ibpA | *Phytobacter ursingii* | Pu-PT4h | | CKBOMC_00018 | BAC0194\|ibpA\|sp\|P0C054\|IBPA_ECOLI | 94.161 | 137 | 8 | 0 | 1 | 137 | 1 | 137 | 1.9e-95 | 266 | 100 | BAC0194\|ibpA\|sp\|P0C054\|IBPA_ECOLI |
| 5901_chromosome | ibpB | *Phytobacter ursingii* | Pu-PT4h | | CKBOMC_00019 | BAC0195\|ibpB\|sp\|P0C058\|IBPB_ECOLI | 80.986 | 142 | 27 | 0 | 1 | 142 | 1 | 142 | 5,01E-70 | 243 | 100 | BAC0195\|ibpB\|sp\|P0C058\|IBPB_ECOLI |
| 5901_chromosome | iclR | *Phytobacter ursingii* | Pu-PT4h | | CKBOMC_05202 | BAC0196\|iclR\|sp\|P16528\|ICLR_ECOLI | 87.226 | 274 | 35 | 0 | 1 | 274 | 1 | 274 | 0 | 495 | 99 | BAC0196\|iclR\|sp\|P16528\|ICLR_ECOLI |
| 5901_chromosome | kexD | *Phytobacter ursingii* | Pu-PT4h | | CKBOMC_02602 | BAC0492\|kexD\|tr\|A6TA71\|A6TA71_KLEP7 | 86.307 | 1037 | 142 | 0 | 1 | 1037 | 1 | 1037 | 0 | 1837 | 99 | BAC0492\|kexD\|tr\|A6TA71\|A6TA71_KLEP7 |
| 5901_chromosome | kpnE | *Phytobacter ursingii* | Pu-PT4h | | CKBOMC_02723 | BAC0476\|kpnE\|tr\|C4X7Z3\|C4X7Z3_KLEPN | 80 | 120 | 24 | 0 | 1 | 120 | 1 | 120 | 4.06e-64 | 186 | 100 | BAC0476\|kpnE\|tr\|C4X7Z3\|C4X7Z3_KLEPN |
| 5901_chromosome | kpnF | *Phytobacter ursingii* | Pu-PT4h | | CKBOMC_02724 | BAC0477\|kpnF\|tr\|C4X7Z4\|C4X7Z4_KLEPN | 82.569 | 109 | 19 | 0 | 1 | 109 | 1 | 109 | 3.55e-61 | 177 | 100 | BAC0477\|kpnF\|tr\|C4X7Z4\|C4X7Z4_KLEPN |
| 5901_chromosome | kpnO | *Phytobacter ursingii* | Pu-PT4h | | CKBOMC_01735 | BAC0529\|kpnO\|tr\|C4XBC3\|C4XBC3_KLEPN | 80.8 | 375 | 60 | 3 | 1 | 373 | 1 | 365 | 0 | 600 | 100 | BAC0529\|kpnO\|tr\|C4XBC3\|C4XBC3_KLEPN |
| 5901_chromosome | marA | *Phytobacter ursingii* | Pu-PT4h | | CKBOMC_02808 | BAC0560\|marA\|sp\|P0ACH5\|MARA_ECOLI | 92.126 | 127 | 10 | 0 | 1 | 127 | 1 | 127 | 2,63E-71 | 245 | 100 | BAC0560\|marA\|sp\|P0ACH5\|MARA_ECOLI |
| 5901_chromosome | marR | *Phytobacter ursingii* | Pu-PT4h | | CKBOMC_02809 | BAC0561\|marR\|sp\|P27245\|MARR_ECOLI | 87.5 | 144 | 18 | 0 | 11 | 154 | 1 | 144 | 5,68E-79 | 266 | 94 | BAC0561\|marR\|sp\|P27245\|MARR_ECOLI |
| 5901_chromosome | mdfA/cmr | *Phytobacter ursingii* | Pu-PT4h | | CKBOMC_03810 | BAC0208\|mdfA/cmr\|sp\|P0AEY8\|MDFA_ECO | 86.308 | 409 | 56 | 0 | 1 | 409 | 1 | 409 | 0 | 713 | 99 | BAC0208\|mdfA/cmr\|sp\|P0AEY8\|MDFA_ECOL |
| 5901_chromosome | mdtB/yegN | *Phytobacter ursingii* | Pu-PT4h | | CKBOMC_01846 | BAC0211\|mdtB/yegN\|sp\|P76398\|MDTB_ECO | 89.904 | 1040 | 105 | 0 | 1 | 1040 | 1 | 1040 | 0 | 1832 | 100 | BAC0211\|mdtB/yegN\|sp\|P76398\|MDTB_ECOL |
| 5901_chromosome | mdtC/yegO | *Phytobacter ursingii* | Pu-PT4h | | CKBOMC_01845 | BAC0212\|mdtC/yegO\|sp\|P76399\|MDTC_ECO | 89.951 | 1025 | 103 | 0 | 1 | 1025 | 1 | 1025 | 0 | 1828 | 100 | BAC0212\|mdtC/yegO\|sp\|P76399\|MDTC_ECO |
| 5901_chromosome | mdtG/yceE | *Phytobacter ursingii* | Pu-PT4h | | CKBOMC_02212 | BAC0215\|mdtG/yceE\|sp\|P25744\|MDTG_ECO | 84.328 | 402 | 60 | 1 | 2 | 403 | 5 | 403 | 0 | 660 | 98 | BAC0215\|mdtG/yceE\|sp\|P25744\|MDTG_ECO |
| 5901_chromosome | mdtK/ydhE | *Phytobacter ursingii* | Pu-PT4h | | CKBOMC_02504 | BAC0218\|mdtK/ydhE\|sp\|P37340\|MDTK_ECO | 88.84 | 457 | 51 | 0 | 1 | 457 | 1 | 457 | 0 | 810 | 100 | BAC0218\|mdtK/ydhE\|sp\|P37340\|MDTK_ECOL |
| 5901_chromosome | mgtA | *Phytobacter ursingii* | Pu-PT4h | | CKBOMC_04963 | BAC0087\|mgtA\|sp\|P0ABB8\|ATMA_ECOLI | 85.683 | 901 | 126 | 1 | 1 | 901 | 1 | 898 | 0 | 1607 | 100 | BAC0087\|mgtA\|sp\|P0ABB8\|ATMA_ECOLI |
| 5901_chromosome | mntH/yfeP | *Phytobacter ursingii* | Pu-PT4h | | CKBOMC_01594 | BAC0251\|mntH/yfeP\|sp\|P0A769\|MNTH_ECO | 89.563 | 412 | 43 | 0 | 1 | 412 | 1 | 412 | 0 | 728 | 100 | BAC0251\|mntH/yfeP\|sp\|P0A769\|MNTH_ECOL |
| 5901_chromosome | mntP/yebN | *Phytobacter ursingii* | Pu-PT4h | | CKBOMC_03469 | BAC0252\|mntP/yebN\|sp\|P76264\|MNTP_ECO | 84.409 | 186 | 29 | 0 | 1 | 186 | 1 | 186 | 3,61E-100 | 323 | 99 | BAC0252\|mntP/yebN\|sp\|P76264\|MNTP_ECO |
| 5901_chromosome | mntR | *Phytobacter ursingii* | Pu-PT4h | | CKBOMC_03856 | BAC0253\|mntR\|sp\|P0A9F1\|MNTR_ECOLI | 88.235 | 153 | 17 | 1 | 1 | 152 | 1 | 153 | 2.04e-93 | 263 | 97 | BAC0253\|mntR\|sp\|P0A9F1\|MNTR_ECOLI |
| 5901_chromosome | modA | *Phytobacter ursingii* | Pu-PT4h | | CKBOMC_03916 | BAC0609\|modA\|sp\|P37329\|MODA_ECOLI | 84.314 | 255 | 40 | 0 | 1 | 255 | 1 | 255 | 2,11E-145 | 443 | 99 | BAC0609\|modA\|sp\|P37329\|MODA_ECOLI |
| 5901_chromosome | modB | *Phytobacter ursingii* | Pu-PT4h | | CKBOMC_03915 | BAC0610\|modB\|sp\|P0AF01\|MODB_ECOLI | 92.576 | 229 | 17 | 0 | 1 | 229 | 1 | 229 | 1,09E-125 | 391 | 100 | BAC0610\|modB\|sp\|P0AF01\|MODB_ECOLI |
| 5901_chromosome | modC | *Phytobacter ursingii* | Pu-PT4h | | CKBOMC_03914 | BAC0611\|modC\|sp\|P09833\|MODC_ECOLI | 86.648 | 352 | 47 | 0 | 1 | 352 | 1 | 352 | 0 | 590 | 100 | BAC0611\|modC\|sp\|P09833\|MODC_ECOLI |
| 5901_chromosome | ncrA | *Phytobacter ursingii* | Pu-PT4h | | CKBOMC_00800 | BAC0698\|ncrA\|tr\|Q1KLR2\|Q1KLR2_SERMA | 82.407 | 432 | 76 | 0 | 1 | 432 | 1 | 432 | 0 | 718 | 100 | BAC0698\|ncrA\|tr\|Q1KLR2\|Q1KLR2_SERMA |
| 5901_chromosome | ncrC | *Phytobacter ursingii* | Pu-PT4h | | CKBOMC_00802 | BAC0265\|ncrC\|tr\|D5CKG5\|D5CKG5_ENTCC | 86.649 | 382 | 43 | 2 | 1 | 382 | 1 | 374 | 0 | 683 | 99 | BAC0265\|ncrC\|tr\|D5CKG5\|D5CKG5_ENTCC |
| 5901_chromosome | nfsA | *Phytobacter ursingii* | Pu-PT4h | | CKBOMC_03797 | BAC0540\|nfsA\|sp\|P17117\|NFSA_ECOLI | 82.083 | 240 | 43 | 0 | 1 | 240 | 1 | 240 | 1,55E-129 | 402 | 100 | BAC0540\|nfsA\|sp\|P17117\|NFSA_ECOLI |
| 5901_chromosome | nikA | *Phytobacter ursingii* | Pu-PT4h | | CKBOMC_00334 | BAC0270\|nikA\|sp\|P33590\|NIKA_ECOLI | 81.071 | 523 | 99 | 0 | 1 | 523 | 2 | 524 | 0 | 896 | 100 | BAC0270\|nikA\|sp\|P33590\|NIKA_ECOLI |
| 5901_chromosome | nikB | *Phytobacter ursingii* | Pu-PT4h | | CKBOMC_00333 | BAC0271\|nikB\|sp\|P33591\|NIKB_ECOLI | 83.758 | 314 | 51 | 0 | 1 | 314 | 1 | 314 | 0 | 548 | 100 | BAC0271\|nikB\|sp\|P33591\|NIKB_ECOLI |
| 5901_chromosome | nikC | *Phytobacter ursingii* | Pu-PT4h | | CKBOMC_00332 | BAC0272\|nikC\|sp\|P0AFA9\|NIKC_ECOLI | 84.477 | 277 | 43 | 0 | 1 | 277 | 1 | 277 | 2,11E-146 | 447 | 100 | BAC0272\|nikC\|sp\|P0AFA9\|NIKC_ECOLI |
| 5901_chromosome | nikR | *Phytobacter ursingii* | Pu-PT4h | | CKBOMC_00329 | BAC0275\|nikR\|sp\|P0A6Z6\|NIKR_ECOLI | 85.606 | 132 | 19 | 0 | 1 | 132 | 1 | 132 | 6.87e-72 | 207 | 89 | BAC0275\|nikR\|sp\|P0A6Z6\|NIKR_ECOLI |
| 5901_chromosome | nirB | *Phytobacter ursingii* | Pu-PT4h | | CKBOMC_00801 | BAC0277\|nirB\|tr\|Q6RUG2\|Q6RUG2_KLEOX | 85.393 | 89 | 13 | 0 | 1 | 89 | 1 | 89 | 6,43E-39 | 158 | 100 | BAC0277\|nirB\|tr\|Q6RUG2\|Q6RUG2_KLEOX |
| 5901_chromosome | ostA/lptD | *Phytobacter ursingii* | Pu-PT4h | | CKBOMC_04758 | BAC0296\|ostA/lptD\|sp\|P31554\|LPTD_ECOLI | 82.015 | 784 | 137 | 3 | 9 | 788 | 1 | 784 | 0 | 1363 | 99 | BAC0296\|ostA/lptD\|sp\|P31554\|LPTD_ECOLI |
| 5901_chromosome | oxyRkp | *Phytobacter ursingii* | Pu-PT4h | | CKBOMC_05368 | BAC0536\|oxyRkp\|tr\|C4WZN6\|C4WZN6_KLE | 97.705 | 305 | 7 | 0 | 1 | 305 | 1 | 305 | 0 | 611 | 100 | BAC0536\|oxyRkp\|tr\|C4WZN6\|C4WZN6_KLEP |
| 5901_chromosome | phoB | *Phytobacter ursingii* | Pu-PT4h | | CKBOMC_02349 | BAC0530\|phoB\|tr\|C4X6T6\|C4X6T6_KLEPN | 90.541 | 222 | 21 | 0 | 1 | 222 | 15 | 236 | 2,76E-135 | 415 | 99 | BAC0530\|phoB\|tr\|C4X6T6\|C4X6T6_KLEPN |
| 5901_chromosome | phoR | *Phytobacter ursingii* | Pu-PT4h | | CKBOMC_02348 | BAC0531\|phoR\|tr\|C4X6T5\|C4X6T5_KLEPN | 81.172 | 478 | 89 | 1 | 1 | 477 | 5 | 482 | 0 | 823 | 99 | BAC0531\|phoR\|tr\|C4X6T5\|C4X6T5_KLEPN |
| 5901_chromosome | pitA | *Phytobacter ursingii* | Pu-PT4h | | CKBOMC_00300 | BAC0312\|pitA\|sp\|P0AFJ7\|PITA_ECOLI | 85.772 | 499 | 70 | 1 | 1 | 498 | 1 | 499 | 0 | 848 | 100 | BAC0312\|pitA\|sp\|P0AFJ7\|PITA_ECOLI |
| 5901_chromosome | pstA | *Phytobacter ursingii* | Pu-PT4h | | CKBOMC_05523 | BAC0315\|pstA\|sp\|P07654\|PSTA_ECOLI | 91.186 | 295 | 26 | 0 | 1 | 295 | 1 | 295 | 0 | 541 | 100 | BAC0315\|pstA\|sp\|P07654\|PSTA_ECOLI |
| 5901_chromosome | pstB | *Phytobacter ursingii* | Pu-PT4h | | CKBOMC_05524 | BAC0316\|pstB\|sp\|P0AAH0\|PSTB_ECOLI | 97.276 | 257 | 7 | 0 | 1 | 257 | 1 | 257 | 0 | 526 | 100 | BAC0316\|pstB\|sp\|P0AAH0\|PSTB_ECOLI |
| 5901_chromosome | pstC | *Phytobacter ursingii* | Pu-PT4h | | CKBOMC_05522 | BAC0317\|pstC\|sp\|P0AGH8\|PSTC_ECOLI | 94.671 | 319 | 17 | 0 | 1 | 319 | 1 | 319 | 0 | 593 | 100 | BAC0317\|pstC\|sp\|P0AGH8\|PSTC_ECOLI |
| 5901_chromosome | pstS | *Phytobacter ursingii* | Pu-PT4h | | CKBOMC_05521 | BAC0318\|pstS\|sp\|P0AG82\|PSTS_ECOLI | 87.861 | 346 | 42 | 0 | 1 | 346 | 1 | 346 | 0 | 602 | 100 | BAC0318\|pstS\|sp\|P0AG82\|PSTS_ECOLI |
| 5901_chromosome | rcnR/yohL | *Phytobacter ursingii* | Pu-PT4h | | CKBOMC_01438 | BAC0332\|rcnR/yohL\|sp\|P64530\|RCNR_ECO | 87.778 | 90 | 11 | 0 | 1 | 90 | 1 | 90 | 2,35E-39 | 161 | 100 | BAC0332\|rcnR/yohL\|sp\|P64530\|RCNR_ECOL |
| 5901_chromosome | robA | *Phytobacter ursingii* | Pu-PT4h | | CKBOMC_04823 | BAC0334\|robA\|sp\|P0ACI0\|ROB_ECOLI | 82.007 | 289 | 52 | 0 | 1 | 289 | 1 | 289 | 0 | 498 | 100 | BAC0334\|robA\|sp\|P0ACI0\|ROB_ECOLI |
| 5901_chromosome | rpoS | *Phytobacter ursingii* | Pu-PT4h | | CKBOMC_01212 | BAC0335\|rpoS\|sp\|P35540\|RPOS_SHIFL | 98.788 | 330 | 4 | 0 | 1 | 330 | 1 | 330 | 0 | 652 | 100 | BAC0335\|rpoS\|sp\|P35540\|RPOS_SHIFL |
| 5901_chromosome | smdA | *Phytobacter ursingii* | Pu-PT4h | | CKBOMC_04367 | BAC0353\|smdA\|tr\|A7VN01\|A7VN01_SERMA | 81.431 | 587 | 109 | 0 | 1 | 587 | 1 | 587 | 0 | 954 | 100 | BAC0353\|smdA\|tr\|A7VN01\|A7VN01_SERMA |
| 5901_chromosome | sodA | *Phytobacter ursingii* | Pu-PT4h | | CKBOMC_05421 | BAC0368\|sodA\|sp\|P00448\|SODM_ECOLI | 97.087 | 206 | 6 | 0 | 1 | 206 | 1 | 206 | 1,32E-136 | 417 | 100 | BAC0368\|sodA\|sp\|P00448\|SODM_ECOLI |
| 5901_chromosome | sodB | *Phytobacter ursingii* | Pu-PT4h | | CKBOMC_02516 | BAC0707\|sodB\|sp\|P0AGD3\|SODF_ECOLI | 90.674 | 193 | 18 | 0 | 1 | 193 | 1 | 193 | 4.61e-133 | 366 | 100 | BAC0707\|sodB\|sp\|P0AGD3\|SODF_ECOLI |
| 5901_chromosome | soxR | *Phytobacter ursingii* | Pu-PT4h | | CKBOMC_05134 | BAC0370\|soxR\|sp\|P0ACS2\|SOXR_ECOLI | 90.132 | 152 | 15 | 0 | 1 | 152 | 1 | 152 | 3.24e-102 | 285 | 100 | BAC0370\|soxR\|sp\|P0ACS2\|SOXR_ECOLI |
| 5901_chromosome | soxS | *Phytobacter ursingii* | Pu-PT4h | | CKBOMC_05135 | BAC0371\|soxS\|sp\|P0A9E2\|SOXS_ECOLI | 90.476 | 105 | 10 | 0 | 1 | 105 | 1 | 105 | 4.9e-69 | 197 | 98 | BAC0371\|soxS\|sp\|P0A9E2\|SOXS_ECOLI |
| 5901_chromosome | sugE | *Phytobacter ursingii* | Pu-PT4h | | CKBOMC_05077 | BAC0378\|sugE\|sp\|P69937\|SUGE_ECOLI | 87.5 | 104 | 13 | 0 | 1 | 104 | 1 | 104 | 2.53e-59 | 172 | 99 | BAC0378\|sugE\|sp\|P69937\|SUGE_ECOLI |
| 5901_chromosome | tolC | *Phytobacter ursingii* | Pu-PT4h | | CKBOMC_00849 | BAC0393\|tolC\|sp\|P02930\|TOLC_ECOLI | 86.777 | 484 | 60 | 2 | 1 | 480 | 1 | 484 | 0 | 823 | 99 | BAC0393\|tolC\|sp\|P02930\|TOLC_ECOLI |
| 5901_chromosome | ychH | *Phytobacter ursingii* | Pu-PT4h | | CKBOMC_03215 | BAC0434\|ychH\|sp\|P0AB49\|YCHH_ECOLI | 86.957 | 92 | 11 | 1 | 1 | 91 | 1 | 92 | 1,89E-30 | 139 | 100 | BAC0434\|ychH\|sp\|P0AB49\|YCHH_ECOLI |
| 5901_chromosome | yieF | *Phytobacter ursingii* | Pu-PT4h | | CKBOMC_05530 | BAC0541\|yieF\|sp\|P0AGE6\|YIEF_ECOLI | 83.422 | 187 | 31 | 0 | 1 | 187 | 1 | 187 | 8,88E-103 | 327 | 99 | BAC0541\|yieF\|sp\|P0AGE6\|YIEF_ECOLI |
| 5901_chromosome | zntR/yhdM | *Phytobacter ursingii* | Pu-PT4h | | CKBOMC_00514 | BAC0462\|zntR/yhdM\|sp\|P0ACS5\|ZNTR_ECO | 86.429 | 140 | 19 | 0 | 1 | 140 | 1 | 140 | 8.27e-91 | 255 | 99 | BAC0462\|zntR/yhdM\|sp\|P0ACS5\|ZNTR_ECO |
| 5901_chromosome | znuB/yebI | *Phytobacter ursingii* | Pu-PT4h | | CKBOMC_03513 | BAC0464\|znuB/yebI\|sp\|P39832\|ZNUB_ECOL | 92.337 | 261 | 20 | 0 | 1 | 261 | 1 | 261 | 7,69E-158 | 475 | 100 | BAC0464\|znuB/yebI\|sp\|P39832\|ZNUB_ECOLI |
| 5901_chromosome | znuC/yebM | *Phytobacter ursingii* | Pu-PT4h | | CKBOMC_03512 | BAC0465\|znuC/yebM\|sp\|P0A9X1\|ZNUC_EC | 88 | 250 | 30 | 0 | 1 | 250 | 1 | 250 | 6,78E-149 | 449 | 99 | BAC0465\|znuC/yebM\|sp\|P0A9X1\|ZNUC_ECO |
| 5901_chromosome | zraR/hydH | *Phytobacter ursingii* | Pu-PT4h | | CKBOMC_05217 | BAC0467\|zraR/hydH\|sp\|P14375\|ZRAR_ECO | 82.432 | 444 | 74 | 2 | 1 | 443 | 1 | 441 | 0 | 736 | 100 | BAC0467\|zraR/hydH\|sp\|P14375\|ZRAR_ECOL |
| 5901_chromosome | zupT/ygiE | *Phytobacter ursingii* | Pu-PT4h | | CKBOMC_00845 | BAC0469\|zupT/ygiE\|sp\|P0A8H3\|ZUPT_ECO | 88.803 | 259 | 27 | 1 | 1 | 259 | 1 | 257 | 1,59E-140 | 431 | 100 | BAC0469\|zupT/ygiE\|sp\|P0A8H3\|ZUPT_ECOL |
| 5901_chromosome | zur/yjbK | *Phytobacter ursingii* | Pu-PT4h | | CKBOMC_05152 | BAC0470\|zur/yjbK\|sp\|P0AC51\|ZUR_ECOLI | 88.304 | 171 | 20 | 0 | 1 | 171 | 1 | 171 | 1.9e-114 | 317 | 100 | BAC0470\|zur/yjbK\|sp\|P0AC51\|ZUR_ECOLI |
| 5901_plasmid_AA831_1 | arsA | *Phytobacter ursingii* | Pu-PT4h | 9 | JBFKFO_0137 | BAC0030\|arsA\|sp\|P52145\|ARSA2_ECOLX | 99.142 | 583 | 5 | 0 | 1 | 583 | 1 | 583 | 0 | 1181 | 100 | BAC0030\|arsA\|sp\|P52145\|ARSA2_ECOLX |
| 5901_plasmid_AA831_1 | arsB | *Phytobacter ursingii* | Pu-PT4h | 9 | JBFKFO_0138 | BAC0576\|arsB\|sp\|P52146\|ARSB2_ECOLX | 99.534 | 429 | 2 | 0 | 1 | 429 | 1 | 429 | 0 | 822 | 100 | BAC0576\|arsB\|sp\|P52146\|ARSB2_ECOLX |
| 5901_plasmid_AA831_1 | arsC | *Phytobacter ursingii* | Pu-PT4h | 9 | JBFKFO_0139 | BAC0583\|arsC\|sp\|P52147\|ARSC2_ECOLX | 99.291 | 141 | 1 | 0 | 1 | 141 | 1 | 141 | 1.43e-102 | 285 | 100 | BAC0583\|arsC\|sp\|P52147\|ARSC2_ECOLX |
| 5901_plasmid_AA831_1 | arsD | *Phytobacter ursingii* | Pu-PT4h | 9 | JBFKFO_0136 | BAC0587\|arsD\|sp\|P52148\|ARSD2_ECOLX | 98.333 | 120 | 2 | 0 | 1 | 120 | 1 | 120 | 1,76E-71 | 245 | 100 | BAC0587\|arsD\|sp\|P52148\|ARSD2_ECOLX |
| 5901_plasmid_AA831_1 | arsR | *Phytobacter ursingii* | Pu-PT4h | 9 | JBFKFO_0135 | BAC0591\|arsR\|sp\|P52144\|ARSR2_ECOLX | 100 | 117 | 0 | 0 | 1 | 117 | 1 | 117 | 2.09e-84 | 237 | 100 | BAC0591\|arsR\|sp\|P52144\|ARSR2_ECOLX |
| 5901_plasmid_AA831_1 | merA | *Phytobacter ursingii* | Pu-PT4h | 9 | JBFKFO_0119 | sp\|P94702\|MERA_ENTAG | 99.643 | 561 | 2 | 0 | 1 | 561 | 1 | 561 | 0 | 1133 | 100 | sp\|P94702\|MERA_ENTAG |
| 5901_plasmid_AA831_1 | merC | *Phytobacter ursingii* | Pu-PT4h | 9 | JBFKFO_0118 | BAC0664\|merC\|tr\|O66048\|O66048_PSEST | 80.142 | 141 | 28 | 0 | 1 | 141 | 1 | 141 | 2,01E-63 | 226 | 100 | BAC0664\|merC\|tr\|O66048\|O66048_PSEST |
| 5901_plasmid_AA831_1 | merD | *Phytobacter ursingii* | Pu-PT4h | 9 | JBFKFO_0120 | sp\|P0A2Q7\|MERD_ENTAG | 100 | 121 | 0 | 0 | 1 | 121 | 1 | 121 | 1.72e-83 | 235 | 100 | sp\|P0A2Q7\|MERD_ENTAG |
| 5901_plasmid_AA831_1 | merE | *Phytobacter ursingii* | Pu-PT4h | 9 | JBFKFO_0121 | BAC0672\|merE\|tr\|Q79BE4\|Q79BE4_PSEST | 96.154 | 78 | 3 | 0 | 1 | 78 | 1 | 78 | 2,00E-51 | 150 | 100 | BAC0672\|merE\|tr\|Q79BE4\|Q79BE4_PSEST |
| 5901_plasmid_AA831_1 | merP | *Phytobacter ursingii* | Pu-PT4h | 9 | JBFKFO_0117 | sp\|P0A218\|MERP_ENTCL | 100 | 91 | 0 | 0 | 1 | 91 | 1 | 91 | 9,90E-49 | 182 | 100 | sp\|P0A218\|MERP_ENTCL |
| 5901_plasmid_AA831_1 | merR | *Phytobacter ursingii* | Pu-PT4h | 9 | JBFKFO_0115 | BAC0689\|merR\|tr\|Q934S8\|Q934S8_THIFE | 88.742 | 151 | 17 | 0 | 1 | 151 | 1 | 151 | 1.76e-98 | 275 | 100 | BAC0689\|merR\|tr\|Q934S8\|Q934S8_THIFE |
| 5901_plasmid_AA831_1 | merT | *Phytobacter ursingii* | Pu-PT4h | 9 | JBFKFO_0116 | sp\|P94700\|MERT_ENTAG | 100 | 126 | 0 | 0 | 1 | 126 | 1 | 126 | 2,49E-73 | 250 | 100 | sp\|P94700\|MERT_ENTAG |
| 5901_plasmid_AA831_1 | pcoA | *Phytobacter ursingii* | Pu-PT4h | 9 | JBFKFO_0038 | BAC0303\|pcoA\|sp\|Q47452\|PCOA_ECOLX | 100 | 605 | 0 | 0 | 1 | 605 | 1 | 605 | 0 | 1255 | 100 | BAC0303\|pcoA\|sp\|Q47452\|PCOA_ECOLX |
| 5901_plasmid_AA831_1 | pcoB | *Phytobacter ursingii* | Pu-PT4h | 9 | JBFKFO_0037 | BAC0304\|pcoB\|sp\|Q47453\|PCOB_ECOLX | 99.662 | 296 | 1 | 0 | 1 | 296 | 1 | 296 | 0 | 607 | 100 | BAC0304\|pcoB\|sp\|Q47453\|PCOB_ECOLX |
| 5901_plasmid_AA831_1 | pcoC | *Phytobacter ursingii* | Pu-PT4h | 9 | JBFKFO_0036 | BAC0305\|pcoC\|sp\|Q47454\|PCOC_ECOLX | 100 | 126 | 0 | 0 | 1 | 126 | 1 | 126 | 1,04E-75 | 256 | 100 | BAC0305\|pcoC\|sp\|Q47454\|PCOC_ECOLX |
| 5901_plasmid_AA831_1 | pcoD | *Phytobacter ursingii* | Pu-PT4h | 9 | JBFKFO_0035 | BAC0306\|pcoD\|sp\|Q47455\|PCOD_ECOLX | 100 | 309 | 0 | 0 | 1 | 309 | 1 | 309 | 0 | 612 | 100 | BAC0306\|pcoD\|sp\|Q47455\|PCOD_ECOLX |
| 5901_plasmid_AA831_1 | pcoE | *Phytobacter ursingii* | Pu-PT4h | 9 | JBFKFO_0032 | BAC0307\|pcoE\|sp\|Q47459\|PCOE_ECOLX | 90.972 | 144 | 13 | 0 | 1 | 144 | 1 | 144 | 1.94e-83 | 237 | 100 | BAC0307\|pcoE\|sp\|Q47459\|PCOE_ECOLX |
| 5901_plasmid_AA831_1 | pcoR | *Phytobacter ursingii* | Pu-PT4h | 9 | JBFKFO_0034 | BAC0308\|pcoR\|sp\|Q47456\|PCOR_ECOLX | 100 | 226 | 0 | 0 | 1 | 226 | 1 | 226 | 6,75E-153 | 457 | 100 | BAC0308\|pcoR\|sp\|Q47456\|PCOR_ECOLX |
| 5901_plasmid_AA831_1 | pcoS | *Phytobacter ursingii* | Pu-PT4h | 9 | JBFKFO_0033 | BAC0309\|pcoS\|sp\|Q47457\|PCOS_ECOLX | 98.712 | 466 | 6 | 0 | 1 | 466 | 1 | 466 | 0 | 945 | 100 | BAC0309\|pcoS\|sp\|Q47457\|PCOS_ECOLX |
| 5901_plasmid_AA831_1 | silA | *Phytobacter ursingii* | Pu-PT4h | 9 | JBFKFO_0045 | BAC0341\|silA\|sp\|Q9ZHC9\|SILA_SALTM | 99.141 | 1048 | 9 | 0 | 1 | 1048 | 1 | 1048 | 0 | 2103 | 100 | BAC0341\|silA\|sp\|Q9ZHC9\|SILA_SALTM |
| 5901_plasmid_AA831_1 | silB | *Phytobacter ursingii* | Pu-PT4h | 9 | JBFKFO_0046 | BAC0342\|silB\|sp\|Q9ZHD0\|SILB_SALTM | 96.047 | 430 | 17 | 0 | 1 | 430 | 1 | 430 | 0 | 857 | 100 | BAC0342\|silB\|sp\|Q9ZHD0\|SILB_SALTM |
| 5901_plasmid_AA831_1 | silC | *Phytobacter ursingii* | Pu-PT4h | 9 | JBFKFO_0048 | BAC0343\|silC\|sp\|Q9ZHD2\|SILC_SALTM | 96.746 | 461 | 15 | 0 | 1 | 461 | 1 | 461 | 0 | 908 | 100 | BAC0343\|silC\|sp\|Q9ZHD2\|SILC_SALTM |
| 5901_plasmid_AA831_1 | silF | *Phytobacter ursingii* | Pu-PT4h | 9 | JBFKFO_0047 | tr\|R4WBT7\|R4WBT7_KLEPN | 97.436 | 117 | 3 | 0 | 1 | 117 | 1 | 117 | 1.37e-82 | 232 | 100 | tr\|R4WBT7\|R4WBT7_KLEPN |
| 5901_plasmid_AA831_1 | silP | *Phytobacter ursingii* | Pu-PT4h | 9 | JBFKFO_0043 | BAC0346\|silP\|sp\|Q9ZHC7\|SILP_SALTM | 98.403 | 814 | 12 | 1 | 1 | 813 | 11 | 824 | 0 | 1629 | 100 | BAC0346\|silP\|sp\|Q9ZHC7\|SILP_SALTM |
| 5901_plasmid_AA831_1 | silR | *Phytobacter ursingii* | Pu-PT4h | 9 | JBFKFO_0049 | BAC0347\|silR\|sp\|Q9ZHD3\|SILR_SALTM | 92.982 | 228 | 14 | 2 | 1 | 226 | 1 | 228 | 1,07E-136 | 419 | 100 | BAC0347\|silR\|sp\|Q9ZHD3\|SILR_SALTM |
| 5901_plasmid_AA831_1 | silS | *Phytobacter ursingii* | Pu-PT4h | 9 | JBFKFO_0050 | BAC0348\|silS\|sp\|Q9ZHD4\|SILS_SALTM | 91.498 | 494 | 38 | 3 | 1 | 490 | 1 | 494 | 0 | 907 | 99 | BAC0348\|silS\|sp\|Q9ZHD4\|SILS_SALTM |
| 5901_plasmid_AA831_2 | arsA | *Phytobacter ursingii* | Pu-PT4h | 46 | HEHGOF_010 | BAC0030\|arsA\|sp\|P52145\|ARSA2_ECOLX | 99.142 | 583 | 5 | 0 | 1 | 583 | 1 | 583 | 0 | 1181 | 100 | BAC0030\|arsA\|sp\|P52145\|ARSA2_ECOLX |
| 5901_plasmid_AA831_2 | arsB | *Phytobacter ursingii* | Pu-PT4h | 46 | HEHGOF_011 | BAC0576\|arsB\|sp\|P52146\|ARSB2_ECOLX | 99.534 | 429 | 2 | 0 | 1 | 429 | 1 | 429 | 0 | 822 | 100 | BAC0576\|arsB\|sp\|P52146\|ARSB2_ECOLX |
| 5901_plasmid_AA831_2 | arsC | *Phytobacter ursingii* | Pu-PT4h | 46 | HEHGOF_012 | BAC0583\|arsC\|sp\|P52147\|ARSC2_ECOLX | 99.291 | 141 | 1 | 0 | 1 | 141 | 1 | 141 | 1.43e-102 | 285 | 100 | BAC0583\|arsC\|sp\|P52147\|ARSC2_ECOLX |

| | | | | | | | | | | | | | | | | | | |
|---|---|---|---|---|---|---|---|---|---|---|---|---|---|---|---|---|---|---|
| 5901_plasmid_AA831_2 | arsD | *Phytobacter ursingii* | Pu-PT4h | 46 | HEHGOF_009 | BAC0587\|arsD\|sp\|P52148\|ARSD2_ECOLX | 98.333 | 120 | 2 | 0 | 1 | 120 | 1 | 120 | 1,76E-71 | 245 | 100 | BAC0587\|arsD\|sp\|P52148\|ARSD2_ECOLX |
| 5901_plasmid_AA831_2 | arsR | *Phytobacter ursingii* | Pu-PT4h | 46 | HEHGOF_008 | BAC0591\|arsR\|sp\|P52144\|ARSR2_ECOLX | 100 | 117 | 0 | 0 | 1 | 117 | 1 | 117 | 2.09e-84 | 237 | 100 | BAC0591\|arsR\|sp\|P52144\|ARSR2_ECOLX |
| 5901_plasmid_AA919 | arsA | *Phytobacter ursingii* | Pu-PT4h | 45 | DDOGML_054 | BAC0030\|arsA\|sp\|P52145\|ARSA2_ECOLX | 99.142 | 583 | 5 | 0 | 1 | 583 | 1 | 583 | 0 | 1181 | 100 | BAC0030\|arsA\|sp\|P52145\|ARSA2_ECOLX |
| 5901_plasmid_AA919 | arsB | *Phytobacter ursingii* | Pu-PT4h | 45 | DDOGML_053 | BAC0576\|arsB\|sp\|P52146\|ARSB2_ECOLX | 99.534 | 429 | 2 | 0 | 1 | 429 | 1 | 429 | 0 | 822 | 100 | BAC0576\|arsB\|sp\|P52146\|ARSB2_ECOLX |
| 5901_plasmid_AA919 | arsC | *Phytobacter ursingii* | Pu-PT4h | 45 | DDOGML_052 | BAC0583\|arsC\|sp\|P52147\|ARSC2_ECOLX | 99.291 | 141 | 1 | 0 | 1 | 141 | 1 | 141 | 1.43e-102 | 285 | 100 | BAC0583\|arsC\|sp\|P52147\|ARSC2_ECOLX |
| 5901_plasmid_AA919 | arsD | *Phytobacter ursingii* | Pu-PT4h | 45 | DDOGML_055 | BAC0587\|arsD\|sp\|P52148\|ARSD2_ECOLX | 98.333 | 120 | 2 | 0 | 1 | 120 | 1 | 120 | 1,76E-71 | 245 | 100 | BAC0587\|arsD\|sp\|P52148\|ARSD2_ECOLX |
| 5901_plasmid_AA919 | merA | *Phytobacter ursingii* | Pu-PT4h | 45 | DDOGML_066 | sp\|P00392\|MERA_PSEAI | 99.822 | 561 | 1 | 0 | 1 | 561 | 1 | 561 | 0 | 1136 | 100 | sp\|P00392\|MERA_PSEAI |
| 5901_plasmid_AA919 | merD | *Phytobacter ursingii* | Pu-PT4h | 45 | DDOGML_067 | BAC0668\|merD\|tr\|Q5NUV1\|Q5NUV1_RALM | 100 | 121 | 0 | 0 | 1 | 121 | 1 | 121 | 1.34e-83 | 235 | 100 | BAC0668\|merD\|tr\|Q5NUV1\|Q5NUV1_RALME |
| 5901_plasmid_AA919 | merE | *Phytobacter ursingii* | Pu-PT4h | 45 | DDOGML_068 | BAC0671\|merE\|tr\|Q79BG5\|Q79BG5_PSEST | 100 | 78 | 0 | 0 | 1 | 78 | 1 | 78 | 1.09e-53 | 156 | 100 | BAC0671\|merE\|tr\|Q79BG5\|Q79BG5_PSEST |
| 5901_plasmid_AA919 | merP | *Phytobacter ursingii* | Pu-PT4h | 45 | DDOGML_065 | BAC0678\|merP\|tr\|O66016\|O66016_PSEST | 100 | 91 | 0 | 0 | 1 | 91 | 1 | 91 | 8.46e-62 | 178 | 100 | BAC0678\|merP\|tr\|O66016\|O66016_PSEST |
| 5901_plasmid_AA919 | merR | *Phytobacter ursingii* | Pu-PT4h | 45 | DDOGML_063 | BAC0232\|merR\|sp\|P0A183\|MERR_PSEAI | 100 | 144 | 0 | 0 | 1 | 144 | 1 | 144 | 4,41E-91 | 294 | 100 | BAC0232\|merR\|sp\|P0A183\|MERR_PSEAI |
| 5901_plasmid_AA919 | merT | *Phytobacter ursingii* | Pu-PT4h | 45 | DDOGML_064 | BAC0692\|merT\|tr\|Q79BG6\|Q79BG6_PSEST | 100 | 116 | 0 | 0 | 1 | 116 | 1 | 116 | 4.23e-80 | 226 | 100 | BAC0692\|merT\|tr\|Q79BG6\|Q79BG6_PSEST |
| 6322_plasmid_1 | merA | *Phytobacter diazotrophicus* | Pd-PT1 | 1 | COEFAP_0059 | sp\|P94702\|MERA_ENTAG | 99.465 | 561 | 3 | 0 | 1 | 561 | 1 | 561 | 0 | 1131 | 100 | sp\|P94702\|MERA_ENTAG |
| 6322_plasmid_1 | merC | *Phytobacter diazotrophicus* | Pd-PT1 | 1 | COEFAP_0060 | BAC0664\|merC\|tr\|O66048\|O66048_PSEST | 80.142 | 141 | 28 | 0 | 1 | 141 | 1 | 141 | 2,01E-63 | 226 | 100 | BAC0664\|merC\|tr\|O66048\|O66048_PSEST |
| 6322_plasmid_1 | merD | *Phytobacter diazotrophicus* | Pd-PT1 | 1 | COEFAP_0058 | sp\|P0A2Q7\|MERD_ENTAG | 100 | 121 | 0 | 0 | 1 | 121 | 1 | 121 | 1.72e-83 | 235 | 100 | sp\|P0A2Q7\|MERD_ENTAG |
| 6322_plasmid_1 | merE | *Phytobacter diazotrophicus* | Pd-PT1 | 1 | COEFAP_0057 | BAC0672\|merE\|tr\|Q79BE4\|Q79BE4_PSEST | 96.154 | 78 | 3 | 0 | 1 | 78 | 1 | 78 | 2,00E-51 | 150 | 100 | BAC0672\|merE\|tr\|Q79BE4\|Q79BE4_PSEST |
| 6322_plasmid_1 | merP | *Phytobacter diazotrophicus* | Pd-PT1 | 1 | COEFAP_0061 | sp\|P0A218\|MERP_ENTCL | 100 | 91 | 0 | 0 | 1 | 91 | 1 | 91 | 9,90E-49 | 182 | 100 | sp\|P0A218\|MERP_ENTCL |
| 6322_plasmid_1 | merR | *Phytobacter diazotrophicus* | Pd-PT1 | 1 | COEFAP_0063 | BAC0689\|merR\|tr\|Q934S8\|Q934S8_THIFE | 88.742 | 151 | 17 | 0 | 1 | 151 | 1 | 151 | 1.76e-98 | 275 | 100 | BAC0689\|merR\|tr\|Q934S8\|Q934S8_THIFE |
| 6322_plasmid_1 | merT | *Phytobacter diazotrophicus* | Pd-PT1 | 1 | COEFAP_0062 | sp\|P94700\|MERT_ENTAG | 100 | 120 | 0 | 0 | 2 | 121 | 7 | 126 | 2.75e-84 | 237 | 99 | sp\|P94700\|MERT_ENTAG |
| 6322_chromosome | acrA | *Phytobacter diazotrophicus* | Pd-PT1 | | HBOCFL_00923 | BAC0005\|acrA\|sp\|P0AE06\|ACRA_ECOLI | 84.171 | 398 | 62 | 1 | 1 | 398 | 1 | 397 | 0 | 642 | 100 | BAC0005\|acrA\|sp\|P0AE06\|ACRA_ECOLI |
| 6322_chromosome | acrB | *Phytobacter diazotrophicus* | Pd-PT1 | | HBOCFL_00922 | BAC0006\|acrB\|sp\|P31224\|ACRB_ECOLI | 89.228 | 1049 | 113 | 0 | 1 | 1049 | 1 | 1049 | 0 | 1907 | 100 | BAC0006\|acrB\|sp\|P31224\|ACRB_ECOLI |
| 6322_chromosome | acrD | *Phytobacter diazotrophicus* | Pd-PT1 | | HBOCFL_04601 | BAC0563\|acrD\|tr\|Q8ZN77\|Q8ZN77_SALTY | 90.725 | 1035 | 96 | 0 | 1 | 1035 | 1 | 1035 | 0 | 1945 | 99 | BAC0563\|acrD\|tr\|Q8ZN77\|Q8ZN77_SALTY |
| 6322_chromosome | actP/yjcG | *Phytobacter diazotrophicus* | Pd-PT1 | | HBOCFL_03562 | BAC0564\|actP/yjcG\|sp\|P32705\|ACTP_ECOL | 90.71 | 549 | 51 | 0 | 1 | 549 | 1 | 549 | 0 | 1009 | 100 | BAC0564\|actP/yjcG\|sp\|P32705\|ACTP_ECOLI |
| 6322_chromosome | arsB | *Phytobacter diazotrophicus* | Pd-PT1 | | HBOCFL_01992 | BAC0577\|arsB\|sp\|P74985\|ARSB_YEREN | 90.443 | 429 | 41 | 0 | 1 | 429 | 1 | 429 | 0 | 769 | 100 | BAC0577\|arsB\|sp\|P74985\|ARSB_YEREN |
| 6322_chromosome | arsC | *Phytobacter diazotrophicus* | Pd-PT1 | | HBOCFL_01993 | BAC0584\|arsC\|sp\|O50595\|ARSC_ACIMA | 83.688 | 141 | 23 | 0 | 1 | 141 | 1 | 141 | 3,01E-75 | 256 | 100 | BAC0584\|arsC\|sp\|O50595\|ARSC_ACIMA |
| 6322_chromosome | arsC | *Phytobacter diazotrophicus* | Pd-PT1 | | HBOCFL_03687 | BAC0584\|arsC\|sp\|O50595\|ARSC_ACIMA | 92.199 | 141 | 11 | 0 | 1 | 141 | 1 | 141 | 3,26E-80 | 269 | 100 | BAC0584\|arsC\|sp\|O50595\|ARSC_ACIMA |
| 6322_chromosome | arsH | *Phytobacter diazotrophicus* | Pd-PT1 | | HBOCFL_01990 | BAC0034\|arsH\|tr\|E8PS81\|E8PS81_YERPE | 92.241 | 232 | 18 | 0 | 1 | 232 | 1 | 232 | 7,10E-150 | 450 | 100 | BAC0034\|arsH\|tr\|E8PS81\|E8PS81_YERPE |
| 6322_chromosome | arsR | *Phytobacter diazotrophicus* | Pd-PT1 | | HBOCFL_01991 | BAC0588\|arsR\|tr\|P74986\|P74986_YEREN | 82.178 | 101 | 17 | 1 | 1 | 100 | 1 | 101 | 9.43e-59 | 172 | 94 | BAC0588\|arsR\|tr\|P74986\|P74986_YEREN |
| 6322_chromosome | baeR | *Phytobacter diazotrophicus* | Pd-PT1 | | HBOCFL_02960 | BAC0039\|baeR\|sp\|P69228\|BAER_ECOLI | 93.75 | 240 | 15 | 0 | 1 | 240 | 1 | 240 | 7,63E-154 | 461 | 100 | BAC0039\|baeR\|sp\|P69228\|BAER_ECOLI |
| 6322_chromosome | bcr | *Phytobacter diazotrophicus* | Pd-PT1 | | HBOCFL_04949 | BAC0041\|bcr\|sp\|P28246\|BCR_ECOLI | 85.859 | 396 | 56 | 0 | 1 | 396 | 1 | 396 | 0 | 662 | 99 | BAC0041\|bcr\|sp\|P28246\|BCR_ECOLI |
| 6322_chromosome | bhsA/ycfR/com | *Phytobacter diazotrophicus* | Pd-PT1 | | HBOCFL_03233 | BAC0049\|bhsA/ycfR/comC\|sp\|P0AB40\|BHSA | 81.176 | 85 | 16 | 0 | 1 | 85 | 1 | 85 | 2,21E-31 | 141 | 100 | BAC0049\|bhsA/ycfR/comC\|sp\|P0AB40\|BHSA_ |
| 6322_chromosome | copA | *Phytobacter diazotrophicus* | Pd-PT1 | | HBOCFL_04051 | BAC0725\|copA\|sp\|Q59385\|COPA_ECOLI | 85.252 | 834 | 122 | 1 | 1 | 833 | 1 | 834 | 0 | 1394 | 100 | BAC0725\|copA\|sp\|Q59385\|COPA_ECOLI |
| 6322_chromosome | corA | *Phytobacter diazotrophicus* | Pd-PT1 | | HBOCFL_01744 | BAC0641\|corA\|sp\|P0A2R8\|CORA_SALTY | 95.253 | 316 | 15 | 0 | 1 | 316 | 1 | 316 | 0 | 616 | 100 | BAC0641\|corA\|sp\|P0A2R8\|CORA_SALTY |
| 6322_chromosome | corC | *Phytobacter diazotrophicus* | Pd-PT1 | | HBOCFL_00610 | BAC0088\|corC\|sp\|P0A2L3\|CORC_SALTY | 93.836 | 292 | 17 | 1 | 1 | 291 | 1 | 292 | 0 | 529 | 100 | BAC0088\|corC\|sp\|P0A2L3\|CORC_SALTY |
| 6322_chromosome | corD | *Phytobacter diazotrophicus* | Pd-PT1 | | HBOCFL_03815 | BAC0644\|corD\|sp\|Q56017\|APAG_SALTY | 84.8 | 125 | 19 | 0 | 1 | 125 | 1 | 125 | 2.34e-77 | 220 | 100 | BAC0644\|corD\|sp\|Q56017\|APAG_SALTY |
| 6322_chromosome | cpxA | *Phytobacter diazotrophicus* | Pd-PT1 | | HBOCFL_04668 | BAC0532\|cpxA\|tr\|C4WZK5\|C4WZK5_KLEPN | 94.53 | 457 | 25 | 0 | 1 | 457 | 1 | 457 | 0 | 822 | 100 | BAC0532\|cpxA\|tr\|C4WZK5\|C4WZK5_KLEPN |
| 6322_chromosome | cpxR | *Phytobacter diazotrophicus* | Pd-PT1 | | HBOCFL_04667 | BAC0533\|cpxR\|tr\|C4WZK6\|C4WZK6_KLEPN | 96.121 | 232 | 9 | 0 | 1 | 232 | 1 | 232 | 4.62e-155 | 425 | 100 | BAC0533\|cpxR\|tr\|C4WZK6\|C4WZK6_KLEPN |
| 6322_chromosome | cueR/ybbI | *Phytobacter diazotrophicus* | Pd-PT1 | | HBOCFL_04009 | BAC0105\|cueR/ybbI\|sp\|P0A9G4\|CUER_EC | 84.328 | 134 | 21 | 0 | 1 | 134 | 1 | 134 | 2.71e-86 | 243 | 97 | BAC0105\|cueR/ybbI\|sp\|P0A9G4\|CUER_ECO |
| 6322_chromosome | cutA | *Phytobacter diazotrophicus* | Pd-PT1 | | HBOCFL_01188 | BAC0113\|cutA\|sp\|P69488\|CUTA_ECOLI | 80.392 | 102 | 20 | 0 | 6 | 107 | 11 | 112 | 8.94e-61 | 177 | 95 | BAC0113\|cutA\|sp\|P69488\|CUTA_ECOLI |
| 6322_chromosome | cutE/lnt | *Phytobacter diazotrophicus* | Pd-PT1 | | HBOCFL_00611 | BAC0115\|cutE/lnt\|sp\|P23930\|LNT_ECOLI | 83.398 | 512 | 85 | 0 | 1 | 512 | 1 | 512 | 0 | 882 | 100 | BAC0115\|cutE/lnt\|sp\|P23930\|LNT_ECOLI |
| 6322_chromosome | dsbA | *Phytobacter diazotrophicus* | Pd-PT1 | | HBOCFL_04728 | BAC0136\|dsbA\|sp\|P0AEG4\|DSBA_ECOLI | 80.769 | 208 | 39 | 1 | 1 | 207 | 1 | 208 | 3,51E-114 | 360 | 100 | BAC0136\|dsbA\|sp\|P0AEG4\|DSBA_ECOLI |
| 6322_chromosome | dsbB | *Phytobacter diazotrophicus* | Pd-PT1 | | HBOCFL_00339 | BAC0137\|dsbB\|sp\|P0A6M2\|DSBB_ECOLI | 82.955 | 176 | 30 | 0 | 1 | 176 | 1 | 176 | 1.18e-112 | 313 | 100 | BAC0137\|dsbB\|sp\|P0A6M2\|DSBB_ECOLI |
| 6322_chromosome | dsbC | *Phytobacter diazotrophicus* | Pd-PT1 | | HBOCFL_04126 | BAC0138\|dsbC\|sp\|P0AEG6\|DSBC_ECOLI | 82.278 | 237 | 41 | 1 | 1 | 237 | 1 | 236 | 5,42E-135 | 412 | 100 | BAC0138\|dsbC\|sp\|P0AEG6\|DSBC_ECOLI |
| 6322_chromosome | emmdR | *Phytobacter diazotrophicus* | Pd-PT1 | | HBOCFL_01088 | BAC0146\|emmdR\|tr\|D5CJ69\|D5CJ69_ENTC | 89.542 | 459 | 48 | 0 | 1 | 459 | 1 | 459 | 0 | 825 | 99 | BAC0146\|emmdR\|tr\|D5CJ69\|D5CJ69_ENTCC |
| 6322_chromosome | emrA | *Phytobacter diazotrophicus* | Pd-PT1 | | HBOCFL_00235 | BAC0147\|emrA\|sp\|P27303\|EMRA_ECOLI | 83.077 | 390 | 66 | 0 | 1 | 390 | 1 | 390 | 0 | 659 | 100 | BAC0147\|emrA\|sp\|P27303\|EMRA_ECOLI |
| 6322_chromosome | emrB | *Phytobacter diazotrophicus* | Pd-PT1 | | HBOCFL_00234 | BAC0148\|emrB\|sp\|P0AEJ0\|EMRB_ECOLI | 94.024 | 502 | 30 | 0 | 1 | 502 | 1 | 502 | 0 | 939 | 98 | BAC0148\|emrB\|sp\|P0AEJ0\|EMRB_ECOLI |
| 6322_chromosome | emrD | *Phytobacter diazotrophicus* | Pd-PT1 | | HBOCFL_01853 | BAC0149\|emrD\|sp\|P31442\|EMRD_ECOLI | 82.308 | 390 | 69 | 0 | 1 | 390 | 1 | 390 | 0 | 566 | 94 | BAC0149\|emrD\|sp\|P31442\|EMRD_ECOLI |
| 6322_chromosome | emrR | *Phytobacter diazotrophicus* | Pd-PT1 | | HBOCFL_00236 | BAC0559\|emrR\|sp\|P0ACR9\|MPRA_ECOLI | 91.429 | 175 | 15 | 0 | 1 | 175 | 1 | 175 | 1,52E-105 | 335 | 99 | BAC0559\|emrR\|sp\|P0ACR9\|MPRA_ECOLI |
| 6322_chromosome | fabI | *Phytobacter diazotrophicus* | Pd-PT1 | | HBOCFL_03052 | BAC0156\|fabI\|sp\|P0AEK4\|FABI_ECOLI | 93.893 | 262 | 16 | 0 | 1 | 262 | 1 | 262 | 0 | 510 | 100 | BAC0156\|fabI\|sp\|P0AEK4\|FABI_ECOLI |
| 6322_chromosome | fieF/yiip | *Phytobacter diazotrophicus* | Pd-PT1 | | HBOCFL_04665 | BAC0167\|fieF/yiip\|sp\|P69380\|FIEF_ECOLI | 88.356 | 292 | 34 | 0 | 1 | 292 | 1 | 292 | 0 | 516 | 99 | BAC0167\|fieF/yiip\|sp\|P69380\|FIEF_ECOLI |
| 6322_chromosome | glpF | *Phytobacter diazotrophicus* | Pd-PT1 | | HBOCFL_04652 | BAC0181\|glpF\|sp\|P0AER0\|GLPF_ECOLI | 89.362 | 282 | 29 | 1 | 1 | 282 | 1 | 281 | 0 | 515 | 100 | BAC0181\|glpF\|sp\|P0AER0\|GLPF_ECOLI |
| 6322_chromosome | ibpA | *Phytobacter diazotrophicus* | Pd-PT1 | | HBOCFL_01843 | BAC0194\|ibpA\|sp\|P0C054\|IBPA_ECOLI | 94.161 | 137 | 8 | 0 | 1 | 137 | 1 | 137 | 9,34E-80 | 265 | 100 | BAC0194\|ibpA\|sp\|P0C054\|IBPA_ECOLI |
| 6322_chromosome | ibpB | *Phytobacter diazotrophicus* | Pd-PT1 | | HBOCFL_01844 | BAC0195\|ibpB\|sp\|P0C058\|IBPB_ECOLI | 80.986 | 142 | 27 | 0 | 1 | 142 | 1 | 142 | 2,54E-70 | 244 | 100 | BAC0195\|ibpB\|sp\|P0C058\|IBPB_ECOLI |
| 6322_chromosome | iclR | *Phytobacter diazotrophicus* | Pd-PT1 | | HBOCFL_03634 | BAC0196\|iclR\|sp\|P16528\|ICLR_ECOLI | 87.591 | 274 | 34 | 0 | 1 | 274 | 1 | 274 | 0 | 497 | 99 | BAC0196\|iclR\|sp\|P16528\|ICLR_ECOLI |
| 6322_chromosome | kexD | *Phytobacter diazotrophicus* | Pd-PT1 | | HBOCFL_02696 | BAC0492\|kexD\|tr\|A6TA71\|A6TA71_KLEP7 | 85.921 | 1037 | 146 | 0 | 1 | 1037 | 1 | 1037 | 0 | 1835 | 99 | BAC0492\|kexD\|tr\|A6TA71\|A6TA71_KLEP7 |
| 6322_chromosome | kpnE | *Phytobacter diazotrophicus* | Pd-PT1 | | HBOCFL_03707 | BAC0476\|kpnE\|tr\|C4X7Z3\|C4X7Z3_KLEPN | 81.667 | 120 | 22 | 0 | 1 | 120 | 1 | 120 | 1.63e-65 | 189 | 100 | BAC0476\|kpnE\|tr\|C4X7Z3\|C4X7Z3_KLEPN |
| 6322_chromosome | kpnF | *Phytobacter diazotrophicus* | Pd-PT1 | | HBOCFL_03708 | BAC0477\|kpnF\|tr\|C4X7Z4\|C4X7Z4_KLEPN | 83.486 | 109 | 18 | 0 | 1 | 109 | 1 | 109 | 6.4e-63 | 182 | 100 | BAC0477\|kpnF\|tr\|C4X7Z4\|C4X7Z4_KLEPN |
| 6322_chromosome | kpnO | *Phytobacter diazotrophicus* | Pd-PT1 | | HBOCFL_04930 | BAC0529\|kpnO\|tr\|C4XBC3\|C4XBC3_KLEPN | 82.4 | 375 | 54 | 3 | 1 | 373 | 1 | 365 | 0 | 606 | 100 | BAC0529\|kpnO\|tr\|C4XBC3\|C4XBC3_KLEPN |
| 6322_chromosome | marA | *Phytobacter diazotrophicus* | Pd-PT1 | | HBOCFL_01018 | BAC0560\|marA\|sp\|P0ACH5\|MARA_ECOLI | 92.126 | 127 | 10 | 0 | 1 | 127 | 1 | 127 | 2,63E-71 | 245 | 100 | BAC0560\|marA\|sp\|P0ACH5\|MARA_ECOLI |
| 6322_chromosome | marR | *Phytobacter diazotrophicus* | Pd-PT1 | | HBOCFL_01017 | BAC0561\|marR\|sp\|P27245\|MARR_ECOLI | 86.806 | 144 | 19 | 0 | 11 | 154 | 1 | 144 | 8.17e-94 | 263 | 94 | BAC0561\|marR\|sp\|P27245\|MARR_ECOLI |
| 6322_chromosome | mdfA/cmr | *Phytobacter diazotrophicus* | Pd-PT1 | | HBOCFL_01278 | BAC0208\|mdfA/cmr\|sp\|P0AEY8\|MDFA_ECO | 87.286 | 409 | 52 | 0 | 1 | 409 | 1 | 409 | 0 | 716 | 99 | BAC0208\|mdfA/cmr\|sp\|P0AEY8\|MDFA_ECOL |
| 6322_chromosome | mdtB/yegN | *Phytobacter diazotrophicus* | Pd-PT1 | | HBOCFL_02956 | BAC0211\|mdtB/yegN\|sp\|P76398\|MDTB_EC | 90.192 | 1040 | 102 | 0 | 1 | 1040 | 1 | 1040 | 0 | 1837 | 100 | BAC0211\|mdtB/yegN\|sp\|P76398\|MDTB_ECO |
| 6322_chromosome | mdtC/yegO | *Phytobacter diazotrophicus* | Pd-PT1 | | HBOCFL_02957 | BAC0212\|mdtC/yegO\|sp\|P76399\|MDTC_EC | 89.561 | 1025 | 107 | 0 | 1 | 1025 | 1 | 1025 | 0 | 1819 | 100 | BAC0212\|mdtC/yegO\|sp\|P76399\|MDTC_ECO |
| 6322_chromosome | mdtG/yceE | *Phytobacter diazotrophicus* | Pd-PT1 | | HBOCFL_03170 | BAC0215\|mdtG/yceE\|sp\|P25744\|MDTG_EC | 83.168 | 404 | 68 | 0 | 2 | 405 | 5 | 408 | 0 | 660 | 99 | BAC0215\|mdtG/yceE\|sp\|P25744\|MDTG_ECO |
| 6322_chromosome | mdtK/ydhE | *Phytobacter diazotrophicus* | Pd-PT1 | | HBOCFL_02198 | BAC0218\|mdtK/ydhE\|sp\|P37340\|MDTK_EC | 89.278 | 457 | 49 | 0 | 1 | 457 | 1 | 457 | 0 | 814 | 100 | BAC0218\|mdtK/ydhE\|sp\|P37340\|MDTK_ECO |
| 6322_chromosome | mgtA | *Phytobacter diazotrophicus* | Pd-PT1 | | HBOCFL_02300 | BAC0087\|mgtA\|sp\|P0ABB8\|ATMA_ECOLI | 85.128 | 901 | 131 | 1 | 1 | 901 | 1 | 898 | 0 | 1600 | 100 | BAC0087\|mgtA\|sp\|P0ABB8\|ATMA_ECOLI |
| 6322_chromosome | mntH/yfeP | *Phytobacter diazotrophicus* | Pd-PT1 | | HBOCFL_04991 | BAC0251\|mntH/yfeP\|sp\|P0A769\|MNTH_EC | 90.291 | 412 | 40 | 0 | 1 | 412 | 1 | 412 | 0 | 731 | 100 | BAC0251\|mntH/yfeP\|sp\|P0A769\|MNTH_ECO |
| 6322_chromosome | mntP/yebN | *Phytobacter diazotrophicus* | Pd-PT1 | | HBOCFL_02674 | BAC0252\|mntP/yebN\|sp\|P76264\|MNTP_EC | 82.796 | 186 | 32 | 0 | 1 | 186 | 1 | 186 | 2.72e-113 | 316 | 99 | BAC0252\|mntP/yebN\|sp\|P76264\|MNTP_ECO |
| 6322_chromosome | mntR | *Phytobacter diazotrophicus* | Pd-PT1 | | HBOCFL_05045 | BAC0253\|mntR\|sp\|P0A9F1\|MNTR_ECOLI | 89.542 | 153 | 15 | 1 | 1 | 152 | 1 | 153 | 6,73E-81 | 269 | 97 | BAC0253\|mntR\|sp\|P0A9F1\|MNTR_ECOLI |
| 6322_chromosome | modA | *Phytobacter diazotrophicus* | Pd-PT1 | | HBOCFL_05103 | BAC0609\|modA\|sp\|P37329\|MODA_ECOLI | 83.529 | 255 | 42 | 0 | 1 | 255 | 1 | 255 | 6.3e-160 | 439 | 99 | BAC0609\|modA\|sp\|P37329\|MODA_ECOLI |
| 6322_chromosome | modB | *Phytobacter diazotrophicus* | Pd-PT1 | | HBOCFL_05102 | BAC0610\|modB\|sp\|P0AF01\|MODB_ECOLI | 91.703 | 229 | 19 | 0 | 1 | 229 | 1 | 229 | 1.23e-140 | 388 | 100 | BAC0610\|modB\|sp\|P0AF01\|MODB_ECOLI |
| 6322_chromosome | modC | *Phytobacter diazotrophicus* | Pd-PT1 | | HBOCFL_05101 | BAC0611\|modC\|sp\|P09833\|MODC_ECOLI | 85.795 | 352 | 50 | 0 | 1 | 352 | 1 | 352 | 0 | 583 | 100 | BAC0611\|modC\|sp\|P09833\|MODC_ECOLI |
| 6322_chromosome | modE | *Phytobacter diazotrophicus* | Pd-PT1 | | HBOCFL_05106 | BAC0608\|modE\|sp\|P0A9G8\|MODE_ECOLI | 82.061 | 262 | 47 | 0 | 1 | 262 | 1 | 262 | 1.69e-141 | 393 | 100 | BAC0608\|modE\|sp\|P0A9G8\|MODE_ECOLI |
| 6322_chromosome | nfsA | *Phytobacter diazotrophicus* | Pd-PT1 | | HBOCFL_01262 | BAC0540\|nfsA\|sp\|P17117\|NFSA_ECOLI | 81.667 | 240 | 44 | 0 | 1 | 240 | 1 | 240 | 3,13E-128 | 398 | 100 | BAC0540\|nfsA\|sp\|P17117\|NFSA_ECOLI |
| 6322_chromosome | nikA | *Phytobacter diazotrophicus* | Pd-PT1 | | HBOCFL_00538 | BAC0270\|nikA\|sp\|P33590\|NIKA_ECOLI | 80.88 | 523 | 100 | 0 | 1 | 523 | 2 | 524 | 0 | 899 | 100 | BAC0270\|nikA\|sp\|P33590\|NIKA_ECOLI |
| 6322_chromosome | nikB | *Phytobacter diazotrophicus* | Pd-PT1 | | HBOCFL_00537 | BAC0271\|nikB\|sp\|P33591\|NIKB_ECOLI | 84.076 | 314 | 50 | 0 | 1 | 314 | 1 | 314 | 0 | 548 | 100 | BAC0271\|nikB\|sp\|P33591\|NIKB_ECOLI |
| 6322_chromosome | nikC | *Phytobacter diazotrophicus* | Pd-PT1 | | HBOCFL_00536 | BAC0272\|nikC\|sp\|P0AFA9\|NIKC_ECOLI | 84.477 | 277 | 43 | 0 | 1 | 277 | 1 | 277 | 5.59e-163 | 449 | 100 | BAC0272\|nikC\|sp\|P0AFA9\|NIKC_ECOLI |
| 6322_chromosome | nikR | *Phytobacter diazotrophicus* | Pd-PT1 | | HBOCFL_00533 | BAC0275\|nikR\|sp\|P0A6Z6\|NIKR_ECOLI | 81.818 | 132 | 24 | 0 | 1 | 132 | 1 | 132 | 2.55e-68 | 198 | 89 | BAC0275\|nikR\|sp\|P0A6Z6\|NIKR_ECOLI |
| 6322_chromosome | oqxA | *Phytobacter diazotrophicus* | Pd-PT1 | | HBOCFL_01313 | BAC0294\|oqxA\|tr\|Q69HW3\|Q69HW3_ECOL | 90.537 | 391 | 37 | 0 | 1 | 391 | 1 | 391 | 0 | 684 | 100 | BAC0294\|oqxA\|tr\|Q69HW3\|Q69HW3_ECOLX |
| 6322_chromosome | oqxB | *Phytobacter diazotrophicus* | Pd-PT1 | | HBOCFL_01314 | BAC0295\|oqxB\|tr\|Q69HW2\|Q69HW2_ECOL | 96.952 | 1050 | 32 | 0 | 1 | 1050 | 1 | 1050 | 0 | 2056 | 100 | BAC0295\|oqxB\|tr\|Q69HW2\|Q69HW2_ECOLX |
| 6322_chromosome | ostA/lptD | *Phytobacter diazotrophicus* | Pd-PT1 | | HBOCFL_03819 | BAC0296\|ostA/lptD\|sp\|P31554\|LPTD_ECOL | 82.398 | 784 | 134 | 3 | 9 | 788 | 1 | 784 | 0 | 1366 | 99 | BAC0296\|ostA/lptD\|sp\|P31554\|LPTD_ECOLI |
| 6322_chromosome | oxyRkp | *Phytobacter diazotrophicus* | Pd-PT1 | | HBOCFL_04615 | BAC0536\|oxyRkp\|tr\|C4WZN6\|C4WZN6_KLE | 97.705 | 305 | 7 | 0 | 1 | 305 | 1 | 305 | 0 | 611 | 100 | BAC0536\|oxyRkp\|tr\|C4WZN6\|C4WZN6_KLEP |
| 6322_chromosome | pcoA | *Phytobacter diazotrophicus* | Pd-PT1 | | HBOCFL_00142 | BAC0303\|pcoA\|sp\|Q47452\|PCOA_ECOLX | 100 | 605 | 0 | 0 | 1 | 605 | 1 | 605 | 0 | 1255 | 100 | BAC0303\|pcoA\|sp\|Q47452\|PCOA_ECOLX |
| 6322_chromosome | pcoB | *Phytobacter diazotrophicus* | Pd-PT1 | | HBOCFL_00141 | BAC0304\|pcoB\|sp\|Q47453\|PCOB_ECOLX | 100 | 296 | 0 | 0 | 3 | 298 | 1 | 296 | 0 | 609 | 99 | BAC0304\|pcoB\|sp\|Q47453\|PCOB_ECOLX |
| 6322_chromosome | pcoC | *Phytobacter diazotrophicus* | Pd-PT1 | | HBOCFL_00140 | BAC0305\|pcoC\|sp\|Q47454\|PCOC_ECOLX | 100 | 126 | 0 | 0 | 1 | 126 | 1 | 126 | 1,04E-75 | 256 | 100 | BAC0305\|pcoC\|sp\|Q47454\|PCOC_ECOLX |
| 6322_chromosome | pcoD | *Phytobacter diazotrophicus* | Pd-PT1 | | HBOCFL_00139 | BAC0306\|pcoD\|sp\|Q47455\|PCOD_ECOLX | 99.676 | 309 | 1 | 0 | 1 | 309 | 1 | 309 | 0 | 611 | 100 | BAC0306\|pcoD\|sp\|Q47455\|PCOD_ECOLX |
| 6322_chromosome | pcoE | *Phytobacter diazotrophicus* | Pd-PT1 | | HBOCFL_00136 | BAC0307\|pcoE\|sp\|Q47459\|PCOE_ECOLX | 90.972 | 144 | 13 | 0 | 1 | 144 | 1 | 144 | 1.94e-83 | 237 | 100 | BAC0307\|pcoE\|sp\|Q47459\|PCOE_ECOLX |
| 6322_chromosome | pcoR | *Phytobacter diazotrophicus* | Pd-PT1 | | HBOCFL_00138 | BAC0308\|pcoR\|sp\|Q47456\|PCOR_ECOLX | 99.558 | 226 | 1 | 0 | 1 | 226 | 1 | 226 | 4.31e-167 | 455 | 100 | BAC0308\|pcoR\|sp\|Q47456\|PCOR_ECOLX |
| 6322_chromosome | pcoS | *Phytobacter diazotrophicus* | Pd-PT1 | | HBOCFL_00137 | BAC0309\|pcoS\|sp\|Q47457\|PCOS_ECOLX | 98.712 | 466 | 6 | 0 | 1 | 466 | 1 | 466 | 0 | 945 | 100 | BAC0309\|pcoS\|sp\|Q47457\|PCOS_ECOLX |
| 6322_chromosome | phoB | *Phytobacter diazotrophicus* | Pd-PT1 | | HBOCFL_03251 | BAC0530\|phoB\|tr\|C4X6T6\|C4X6T6_KLEPN | 90.991 | 222 | 20 | 0 | 1 | 222 | 15 | 236 | 3,26E-136 | 417 | 99 | BAC0530\|phoB\|tr\|C4X6T6\|C4X6T6_KLEPN |
| 6322_chromosome | phoR | *Phytobacter diazotrophicus* | Pd-PT1 | | HBOCFL_03250 | BAC0531\|phoR\|tr\|C4X6T5\|C4X6T5_KLEPN | 81.59 | 478 | 87 | 1 | 1 | 477 | 5 | 482 | 0 | 827 | 99 | BAC0531\|phoR\|tr\|C4X6T5\|C4X6T5_KLEPN |

| | | | | | | | | | | | | | | | | | |
|---|---|---|---|---|---|---|---|---|---|---|---|---|---|---|---|---|---|
| 6322_chromosome | pitA | *Phytobacter diazotrophicus* | Pd-PT1 | HBOCFL_00220 | BAC0312\|pitA\|sp\|P0AFJ7\|PITA_ECOLI | 86.172 | 499 | 68 | 1 | 1 | 498 | 1 | 499 | 0 | 848 | 100 | BAC0312\|pitA\|sp\|P0AFJ7\|PITA_ECOLI |
| 6322_chromosome | pstA | *Phytobacter diazotrophicus* | Pd-PT1 | HBOCFL_01813 | BAC0315\|pstA\|sp\|P07654\|PSTA_ECOLI | 91.525 | 295 | 25 | 0 | 1 | 295 | 1 | 295 | 0 | 544 | 100 | BAC0315\|pstA\|sp\|P07654\|PSTA_ECOLI |
| 6322_chromosome | pstB | *Phytobacter diazotrophicus* | Pd-PT1 | HBOCFL_01814 | BAC0316\|pstB\|sp\|P0AAH0\|PSTB_ECOLI | 97.276 | 257 | 7 | 0 | 1 | 257 | 1 | 257 | 0 | 526 | 100 | BAC0316\|pstB\|sp\|P0AAH0\|PSTB_ECOLI |
| 6322_chromosome | pstC | *Phytobacter diazotrophicus* | Pd-PT1 | HBOCFL_01812 | BAC0317\|pstC\|sp\|P0AGH8\|PSTC_ECOLI | 94.984 | 319 | 16 | 0 | 1 | 319 | 1 | 319 | 0 | 594 | 100 | BAC0317\|pstC\|sp\|P0AGH8\|PSTC_ECOLI |
| 6322_chromosome | pstS | *Phytobacter diazotrophicus* | Pd-PT1 | HBOCFL_01811 | BAC0318\|pstS\|sp\|P0AG82\|PSTS_ECOLI | 87.861 | 346 | 42 | 0 | 1 | 346 | 1 | 346 | 0 | 602 | 100 | BAC0318\|pstS\|sp\|P0AG82\|PSTS_ECOLI |
| 6322_chromosome | rcnR/yohL | *Phytobacter diazotrophicus* | Pd-PT1 | HBOCFL_04491 | BAC0332\|rcnR/yohL\|sp\|P64530\|RCNR_ECO | 87.778 | 90 | 11 | 0 | 1 | 90 | 1 | 90 | 2,23E-39 | 161 | 100 | BAC0332\|rcnR/yohL\|sp\|P64530\|RCNR_ECOL |
| 6322_chromosome | robA | *Phytobacter diazotrophicus* | Pd-PT1 | HBOCFL_03751 | BAC0334\|robA\|sp\|P0ACI0\|ROB_ECOLI | 81.315 | 289 | 54 | 0 | 1 | 289 | 1 | 289 | 2,26E-164 | 494 | 100 | BAC0334\|robA\|sp\|P0ACI0\|ROB_ECOLI |
| 6322_chromosome | rpoS | *Phytobacter diazotrophicus* | Pd-PT1 | HBOCFL_02098 | BAC0335\|rpoS\|sp\|P35540\|RPOS_SHIFL | 98.788 | 330 | 4 | 0 | 1 | 330 | 1 | 330 | 0 | 652 | 100 | BAC0335\|rpoS\|sp\|P35540\|RPOS_SHIFL |
| 6322_chromosome | silA | *Phytobacter diazotrophicus* | Pd-PT1 | HBOCFL_00149 | BAC0341\|silA\|sp\|Q9ZHC9\|SILA_SALTM | 99.332 | 1048 | 7 | 0 | 1 | 1048 | 1 | 1048 | 0 | 2106 | 100 | BAC0341\|silA\|sp\|Q9ZHC9\|SILA_SALTM |
| 6322_chromosome | silB | *Phytobacter diazotrophicus* | Pd-PT1 | HBOCFL_00150 | BAC0342\|silB\|sp\|Q9ZHD0\|SILB_SALTM | 96.279 | 430 | 16 | 0 | 1 | 430 | 1 | 430 | 0 | 858 | 100 | BAC0342\|silB\|sp\|Q9ZHD0\|SILB_SALTM |
| 6322_chromosome | silC | *Phytobacter diazotrophicus* | Pd-PT1 | HBOCFL_00152 | BAC0343\|silC\|sp\|Q9ZHD2\|SILC_SALTM | 96.746 | 461 | 15 | 0 | 1 | 461 | 1 | 461 | 0 | 908 | 100 | BAC0343\|silC\|sp\|Q9ZHD2\|SILC_SALTM |
| 6322_chromosome | silE | *Phytobacter diazotrophicus* | Pd-PT1 | HBOCFL_00155 | BAC0344\|silE\|sp\|Q9Z4N3\|SILE_SALTM | 80.42 | 143 | 28 | 0 | 1 | 143 | 1 | 143 | 1.19e-84 | 239 | 100 | BAC0344\|silE\|sp\|Q9Z4N3\|SILE_SALTM |
| 6322_chromosome | silF | *Phytobacter diazotrophicus* | Pd-PT1 | HBOCFL_00151 | tr\|R4WBT7\|R4WBT7_KLEPN | 97.436 | 117 | 3 | 0 | 1 | 117 | 1 | 117 | 1.37e-82 | 232 | 100 | tr\|R4WBT7\|R4WBT7_KLEPN |
| 6322_chromosome | silP | *Phytobacter diazotrophicus* | Pd-PT1 | HBOCFL_00147 | BAC0346\|silP\|sp\|Q9ZHC7\|SILP_SALTM | 98.157 | 814 | 14 | 1 | 1 | 813 | 11 | 824 | 0 | 1625 | 100 | BAC0346\|silP\|sp\|Q9ZHC7\|SILP_SALTM |
| 6322_chromosome | silR | *Phytobacter diazotrophicus* | Pd-PT1 | HBOCFL_00153 | BAC0347\|silR\|sp\|Q9ZHD3\|SILR_SALTM | 92.982 | 228 | 14 | 2 | 1 | 226 | 1 | 228 | 1,07E-136 | 419 | 100 | BAC0347\|silR\|sp\|Q9ZHD3\|SILR_SALTM |
| 6322_chromosome | silS | *Phytobacter diazotrophicus* | Pd-PT1 | HBOCFL_00154 | BAC0348\|silS\|sp\|Q9ZHD4\|SILS_SALTM | 92.713 | 494 | 32 | 3 | 1 | 490 | 1 | 494 | 0 | 922 | 99 | BAC0348\|silS\|sp\|Q9ZHD4\|SILS_SALTM |
| 6322_chromosome | smdA | *Phytobacter diazotrophicus* | Pd-PT1 | HBOCFL_00891 | BAC0353\|smdA\|tr\|A7VN01\|A7VN01_SERMA | 81.261 | 587 | 110 | 0 | 1 | 587 | 1 | 587 | 0 | 951 | 100 | BAC0353\|smdA\|tr\|A7VN01\|A7VN01_SERMA |
| 6322_chromosome | sodA | *Phytobacter diazotrophicus* | Pd-PT1 | HBOCFL_04672 | BAC0368\|sodA\|sp\|P00448\|SODM_ECOLI | 97.087 | 206 | 6 | 0 | 1 | 206 | 1 | 206 | 1,32E-136 | 417 | 100 | BAC0368\|sodA\|sp\|P00448\|SODM_ECOLI |
| 6322_chromosome | sodB | *Phytobacter diazotrophicus* | Pd-PT1 | HBOCFL_02209 | BAC0707\|sodB\|sp\|P0AGD3\|SODF_ECOLI | 90.674 | 193 | 18 | 0 | 1 | 193 | 1 | 193 | 2,05E-117 | 367 | 100 | BAC0707\|sodB\|sp\|P0AGD3\|SODF_ECOLI |
| 6322_chromosome | soxR | *Phytobacter diazotrophicus* | Pd-PT1 | HBOCFL_03572 | BAC0370\|soxR\|sp\|P0ACS2\|SOXR_ECOLI | 88.816 | 152 | 17 | 0 | 1 | 152 | 1 | 152 | 7,89E-86 | 281 | 100 | BAC0370\|soxR\|sp\|P0ACS2\|SOXR_ECOLI |
| 6322_chromosome | soxS | *Phytobacter diazotrophicus* | Pd-PT1 | HBOCFL_03573 | BAC0371\|soxS\|sp\|P0A9E2\|SOXS_ECOLI | 90.476 | 105 | 10 | 0 | 1 | 105 | 1 | 105 | 3.8e-69 | 197 | 98 | BAC0371\|soxS\|sp\|P0A9E2\|SOXS_ECOLI |
| 6322_chromosome | sugE | *Phytobacter diazotrophicus* | Pd-PT1 | HBOCFL_01203 | BAC0378\|sugE\|sp\|P69937\|SUGE_ECOLI | 87.5 | 104 | 13 | 0 | 1 | 104 | 1 | 104 | 3.32e-59 | 172 | 99 | BAC0378\|sugE\|sp\|P69937\|SUGE_ECOLI |
| 6322_chromosome | tolC | *Phytobacter diazotrophicus* | Pd-PT1 | HBOCFL_04259 | BAC0393\|tolC\|sp\|P02930\|TOLC_ECOLI | 86.57 | 484 | 61 | 2 | 1 | 480 | 1 | 484 | 0 | 825 | 99 | BAC0393\|tolC\|sp\|P02930\|TOLC_ECOLI |
| 6322_chromosome | ychH | *Phytobacter diazotrophicus* | Pd-PT1 | HBOCFL_01986 | BAC0434\|ychH\|sp\|P0AB49\|YCHH_ECOLI | 88.043 | 92 | 10 | 1 | 1 | 91 | 1 | 92 | 9,57E-32 | 140 | 100 | BAC0434\|ychH\|sp\|P0AB49\|YCHH_ECOLI |
| 6322_chromosome | yieF | *Phytobacter diazotrophicus* | Pd-PT1 | HBOCFL_01821 | BAC0541\|yieF\|sp\|P0AGE6\|YIEF_ECOLI | 86.631 | 187 | 25 | 0 | 1 | 187 | 1 | 187 | 2.32e-122 | 338 | 99 | BAC0541\|yieF\|sp\|P0AGE6\|YIEF_ECOLI |
| 6322_chromosome | zntR/yhdM | *Phytobacter diazotrophicus* | Pd-PT1 | HBOCFL_02035 | BAC0462\|zntR/yhdM\|sp\|P0ACS5\|ZNTR_EC | 86.861 | 137 | 18 | 0 | 1 | 137 | 1 | 137 | 9.85e-90 | 252 | 99 | BAC0462\|zntR/yhdM\|sp\|P0ACS5\|ZNTR_ECO |
| 6322_chromosome | znuB/yebI | *Phytobacter diazotrophicus* | Pd-PT1 | HBOCFL_02629 | BAC0464\|znuB/yebI\|sp\|P39832\|ZNUB_ECO | 93.103 | 261 | 18 | 0 | 1 | 261 | 1 | 261 | 2,35E-158 | 476 | 100 | BAC0464\|znuB/yebI\|sp\|P39832\|ZNUB_ECOL |
| 6322_chromosome | znuC/yebM | *Phytobacter diazotrophicus* | Pd-PT1 | HBOCFL_02630 | BAC0465\|znuC/yebM\|sp\|P0A9X1\|ZNUC_EC | 88 | 250 | 30 | 0 | 1 | 250 | 1 | 250 | 2,53E-148 | 450 | 99 | BAC0465\|znuC/yebM\|sp\|P0A9X1\|ZNUC_ECO |
| 6322_chromosome | zraR/hydH | *Phytobacter diazotrophicus* | Pd-PT1 | HBOCFL_03949 | BAC0467\|zraR/hydH\|sp\|P14375\|ZRAR_ECO | 83.296 | 443 | 72 | 1 | 1 | 443 | 1 | 441 | 0 | 745 | 100 | BAC0467\|zraR/hydH\|sp\|P14375\|ZRAR_ECOL |
| 6322_chromosome | zupT/ygiE | *Phytobacter diazotrophicus* | Pd-PT1 | HBOCFL_04263 | BAC0469\|zupT/ygiE\|sp\|P0A8H3\|ZUPT_ECO | 88.803 | 259 | 27 | 1 | 1 | 259 | 1 | 257 | 9,00E-142 | 431 | 100 | BAC0469\|zupT/ygiE\|sp\|P0A8H3\|ZUPT_ECOL |
| 6322_chromosome | zur/yjbK | *Phytobacter diazotrophicus* | Pd-PT1 | HBOCFL_03593 | BAC0470\|zur/yjbK\|sp\|P0AC51\|ZUR_ECOLI | 88.304 | 171 | 20 | 0 | 1 | 171 | 1 | 171 | 2.17e-114 | 317 | 100 | BAC0470\|zur/yjbK\|sp\|P0AC51\|ZUR_ECOLI |
| 635_chromosome | acrA | *Phytobacter ursingii* | Pu-PT4d | JOCNOH_04663 | BAC0005\|acrA\|sp\|P0AE06\|ACRA_ECOLI | 84.962 | 399 | 58 | 1 | 1 | 399 | 1 | 397 | 0 | 650 | 100 | BAC0005\|acrA\|sp\|P0AE06\|ACRA_ECOLI |
| 635_chromosome | acrB | *Phytobacter ursingii* | Pu-PT4d | JOCNOH_04664 | BAC0006\|acrB\|sp\|P31224\|ACRB_ECOLI | 89.418 | 1049 | 111 | 0 | 1 | 1049 | 1 | 1049 | 0 | 1913 | 100 | BAC0006\|acrB\|sp\|P31224\|ACRB_ECOLI |
| 635_chromosome | acrD | *Phytobacter ursingii* | Pu-PT4d | JOCNOH_01867 | BAC0563\|acrD\|tr\|Q8ZN77\|Q8ZN77_SALTY | 90.531 | 1035 | 98 | 0 | 1 | 1035 | 1 | 1035 | 0 | 1940 | 99 | BAC0563\|acrD\|tr\|Q8ZN77\|Q8ZN77_SALTY |
| 635_chromosome | actP/yjcG | *Phytobacter ursingii* | Pu-PT4d | JOCNOH_05457 | BAC0564\|actP/yjcG\|sp\|P32705\|ACTP_ECOL | 91.075 | 549 | 49 | 0 | 1 | 549 | 1 | 549 | 0 | 1011 | 100 | BAC0564\|actP/yjcG\|sp\|P32705\|ACTP_ECOLI |
| 635_chromosome | arsA | *Phytobacter ursingii* | Pu-PT4d | JOCNOH_03148 | BAC0030\|arsA\|sp\|P52145\|ARSA2_ECOLX | 99.142 | 583 | 5 | 0 | 1 | 583 | 1 | 583 | 0 | 1181 | 100 | BAC0030\|arsA\|sp\|P52145\|ARSA2_ECOLX |
| 635_chromosome | arsA | *Phytobacter ursingii* | Pu-PT4d | JOCNOH_03512 | BAC0030\|arsA\|sp\|P52145\|ARSA2_ECOLX | 99.142 | 583 | 5 | 0 | 1 | 583 | 1 | 583 | 0 | 1181 | 100 | BAC0030\|arsA\|sp\|P52145\|ARSA2_ECOLX |
| 635_chromosome | arsB | *Phytobacter ursingii* | Pu-PT4d | JOCNOH_03149 | BAC0576\|arsB\|sp\|P52146\|ARSB2_ECOLX | 99.534 | 429 | 2 | 0 | 1 | 429 | 1 | 429 | 0 | 822 | 100 | BAC0576\|arsB\|sp\|P52146\|ARSB2_ECOLX |
| 635_chromosome | arsB | *Phytobacter ursingii* | Pu-PT4d | JOCNOH_03511 | BAC0576\|arsB\|sp\|P52146\|ARSB2_ECOLX | 99.534 | 429 | 2 | 0 | 1 | 429 | 1 | 429 | 0 | 822 | 100 | BAC0576\|arsB\|sp\|P52146\|ARSB2_ECOLX |
| 635_chromosome | arsC | *Phytobacter ursingii* | Pu-PT4d | JOCNOH_03150 | BAC0583\|arsC\|sp\|P52147\|ARSC2_ECOLX | 99.291 | 141 | 1 | 0 | 1 | 141 | 1 | 141 | 1.43e-102 | 285 | 100 | BAC0583\|arsC\|sp\|P52147\|ARSC2_ECOLX |
| 635_chromosome | arsC | *Phytobacter ursingii* | Pu-PT4d | JOCNOH_03510 | BAC0583\|arsC\|sp\|P52147\|ARSC2_ECOLX | 99.291 | 141 | 1 | 0 | 1 | 141 | 1 | 141 | 1.43e-102 | 285 | 100 | BAC0583\|arsC\|sp\|P52147\|ARSC2_ECOLX |
| 635_chromosome | arsD | *Phytobacter ursingii* | Pu-PT4d | JOCNOH_03147 | BAC0587\|arsD\|sp\|P52148\|ARSD2_ECOLX | 98.333 | 120 | 2 | 0 | 1 | 120 | 1 | 120 | 1,76E-71 | 245 | 100 | BAC0587\|arsD\|sp\|P52148\|ARSD2_ECOLX |
| 635_chromosome | arsD | *Phytobacter ursingii* | Pu-PT4d | JOCNOH_03513 | BAC0587\|arsD\|sp\|P52148\|ARSD2_ECOLX | 98.333 | 120 | 2 | 0 | 1 | 120 | 1 | 120 | 1,76E-71 | 245 | 100 | BAC0587\|arsD\|sp\|P52148\|ARSD2_ECOLX |
| 635_chromosome | arsR | *Phytobacter ursingii* | Pu-PT4d | JOCNOH_03146 | BAC0591\|arsR\|sp\|P52144\|ARSR2_ECOLX | 100 | 117 | 0 | 0 | 1 | 117 | 1 | 117 | 2.09e-84 | 237 | 100 | BAC0591\|arsR\|sp\|P52144\|ARSR2_ECOLX |
| 635_chromosome | arsR | *Phytobacter ursingii* | Pu-PT4d | JOCNOH_03514 | BAC0591\|arsR\|sp\|P52144\|ARSR2_ECOLX | 100 | 117 | 0 | 0 | 1 | 117 | 1 | 117 | 2.09e-84 | 237 | 100 | BAC0591\|arsR\|sp\|P52144\|ARSR2_ECOLX |
| 635_chromosome | baeR | *Phytobacter ursingii* | Pu-PT4d | JOCNOH_02166 | BAC0039\|baeR\|sp\|P69228\|BAER_ECOLI | 93.333 | 240 | 16 | 0 | 1 | 240 | 1 | 240 | 1,82E-151 | 457 | 100 | BAC0039\|baeR\|sp\|P69228\|BAER_ECOLI |
| 635_chromosome | bcr | *Phytobacter ursingii* | Pu-PT4d | JOCNOH_02076 | BAC0041\|bcr\|sp\|P28246\|BCR_ECOLI | 86.364 | 396 | 54 | 0 | 1 | 396 | 1 | 396 | 0 | 663 | 99 | BAC0041\|bcr\|sp\|P28246\|BCR_ECOLI |
| 635_chromosome | bhsA/ycfR/com | *Phytobacter ursingii* | Pu-PT4d | JOCNOH_02584 | BAC0049\|bhsA/ycfR/comC\|sp\|P0AB40\|BHSA | 81.176 | 85 | 16 | 0 | 1 | 85 | 1 | 85 | 8.06e-48 | 142 | 100 | BAC0049\|bhsA/ycfR/comC\|sp\|P0AB40\|BHSA_ |
| 635_chromosome | copA | *Phytobacter ursingii* | Pu-PT4d | JOCNOH_04641 | BAC0725\|copA\|sp\|Q59385\|COPA_ECOLI | 84.892 | 834 | 125 | 1 | 1 | 833 | 1 | 834 | 0 | 1397 | 100 | BAC0725\|copA\|sp\|Q59385\|COPA_ECOLI |
| 635_chromosome | corA | *Phytobacter ursingii* | Pu-PT4d | JOCNOH_00751 | BAC0641\|corA\|sp\|P0A2R8\|CORA_SALTY | 95.253 | 316 | 15 | 0 | 1 | 316 | 1 | 316 | 0 | 616 | 100 | BAC0641\|corA\|sp\|P0A2R8\|CORA_SALTY |
| 635_chromosome | corC | *Phytobacter ursingii* | Pu-PT4d | JOCNOH_04334 | BAC0088\|corC\|sp\|P0A2L3\|CORC_SALTY | 94.178 | 292 | 16 | 1 | 1 | 291 | 1 | 292 | 0 | 529 | 100 | BAC0088\|corC\|sp\|P0A2L3\|CORC_SALTY |
| 635_chromosome | corD | *Phytobacter ursingii* | Pu-PT4d | JOCNOH_05094 | BAC0644\|corD\|sp\|Q56017\|APAG_SALTY | 85.6 | 125 | 18 | 0 | 1 | 125 | 1 | 125 | 1,25E-61 | 221 | 100 | BAC0644\|corD\|sp\|Q56017\|APAG_SALTY |
| 635_chromosome | cpxA | *Phytobacter ursingii* | Pu-PT4d | JOCNOH_00634 | BAC0532\|cpxA\|tr\|C4WZK5\|C4WZK5_KLEPN | 94.092 | 457 | 27 | 0 | 1 | 457 | 1 | 457 | 0 | 817 | 100 | BAC0532\|cpxA\|tr\|C4WZK5\|C4WZK5_KLEPN |
| 635_chromosome | cpxR | *Phytobacter ursingii* | Pu-PT4d | JOCNOH_00635 | BAC0533\|cpxR\|tr\|C4WZK6\|C4WZK6_KLEPN | 96.121 | 232 | 9 | 0 | 1 | 232 | 1 | 232 | 4.62e-155 | 425 | 100 | BAC0533\|cpxR\|tr\|C4WZK6\|C4WZK6_KLEPN |
| 635_chromosome | cueR/ybbI | *Phytobacter ursingii* | Pu-PT4d | JOCNOH_04640 | BAC0105\|cueR/ybbI\|sp\|P0A9G4\|CUER_EC | 85.075 | 134 | 20 | 0 | 1 | 134 | 1 | 134 | 9,91E-72 | 244 | 96 | BAC0105\|cueR/ybbI\|sp\|P0A9G4\|CUER_ECO |
| 635_chromosome | cutE/lnt | *Phytobacter ursingii* | Pu-PT4d | JOCNOH_04335 | BAC0115\|cutE/lnt\|sp\|P23930\|LNT_ECOLI | 83.953 | 511 | 82 | 0 | 1 | 511 | 1 | 511 | 0 | 886 | 99 | BAC0115\|cutE/lnt\|sp\|P23930\|LNT_ECOLI |
| 635_chromosome | dsbA | *Phytobacter ursingii* | Pu-PT4d | JOCNOH_00569 | BAC0136\|dsbA\|sp\|P0AEG4\|DSBA_ECOLI | 81.25 | 208 | 38 | 1 | 1 | 207 | 1 | 208 | 5.45e-131 | 362 | 100 | BAC0136\|dsbA\|sp\|P0AEG4\|DSBA_ECOLI |
| 635_chromosome | dsbB | *Phytobacter ursingii* | Pu-PT4d | JOCNOH_03695 | BAC0137\|dsbB\|sp\|P0A6M2\|DSBB_ECOLI | 81.818 | 176 | 32 | 0 | 1 | 176 | 1 | 176 | 2.84e-111 | 310 | 100 | BAC0137\|dsbB\|sp\|P0A6M2\|DSBB_ECOLI |
| 635_chromosome | dsbC | *Phytobacter ursingii* | Pu-PT4d | JOCNOH_01396 | BAC0138\|dsbC\|sp\|P0AEG6\|DSBC_ECOLI | 81.435 | 237 | 43 | 1 | 1 | 237 | 1 | 236 | 4,50E-134 | 413 | 100 | BAC0138\|dsbC\|sp\|P0AEG6\|DSBC_ECOLI |
| 635_chromosome | emmdR | *Phytobacter ursingii* | Pu-PT4d | JOCNOH_02389 | BAC0146\|emmdR\|tr\|D5CJ69\|D5CJ69_ENTC | 89.542 | 459 | 48 | 0 | 1 | 459 | 1 | 459 | 0 | 825 | 99 | BAC0146\|emmdR\|tr\|D5CJ69\|D5CJ69_ENTCC |
| 635_chromosome | emrA | *Phytobacter ursingii* | Pu-PT4d | JOCNOH_01621 | BAC0147\|emrA\|sp\|P27303\|EMRA_ECOLI | 83.077 | 390 | 66 | 0 | 1 | 390 | 1 | 390 | 0 | 660 | 100 | BAC0147\|emrA\|sp\|P27303\|EMRA_ECOLI |
| 635_chromosome | emrB | *Phytobacter ursingii* | Pu-PT4d | JOCNOH_01620 | BAC0148\|emrB\|sp\|P0AEJ0\|EMRB_ECOLI | 93.426 | 502 | 33 | 0 | 1 | 502 | 1 | 502 | 0 | 937 | 98 | BAC0148\|emrB\|sp\|P0AEJ0\|EMRB_ECOLI |
| 635_chromosome | emrD | *Phytobacter ursingii* | Pu-PT4d | JOCNOH_00080 | BAC0149\|emrD\|sp\|P31442\|EMRD_ECOLI | 82.234 | 394 | 69 | 1 | 1 | 394 | 1 | 393 | 0 | 569 | 95 | BAC0149\|emrD\|sp\|P31442\|EMRD_ECOLI |
| 635_chromosome | emrR | *Phytobacter ursingii* | Pu-PT4d | JOCNOH_01622 | BAC0559\|emrR\|sp\|P0ACR9\|MPRA_ECOLI | 90.857 | 175 | 16 | 0 | 1 | 175 | 1 | 175 | 4.55e-121 | 334 | 99 | BAC0559\|emrR\|sp\|P0ACR9\|MPRA_ECOLI |
| 635_chromosome | fabI | *Phytobacter ursingii* | Pu-PT4d | JOCNOH_03230 | BAC0156\|fabI\|sp\|P0AEK4\|FABI_ECOLI | 93.893 | 262 | 16 | 0 | 1 | 262 | 1 | 262 | 0 | 510 | 100 | BAC0156\|fabI\|sp\|P0AEK4\|FABI_ECOLI |
| 635_chromosome | fieF/yiip | *Phytobacter ursingii* | Pu-PT4d | JOCNOH_00637 | BAC0167\|fieF/yiip\|sp\|P69380\|FIEF_ECOLI | 87.671 | 292 | 36 | 0 | 1 | 292 | 1 | 292 | 0 | 516 | 99 | BAC0167\|fieF/yiip\|sp\|P69380\|FIEF_ECOLI |
| 635_chromosome | glpF | *Phytobacter ursingii* | Pu-PT4d | JOCNOH_00650 | BAC0181\|glpF\|sp\|P0AER0\|GLPF_ECOLI | 89.362 | 282 | 29 | 1 | 1 | 282 | 1 | 281 | 0 | 515 | 100 | BAC0181\|glpF\|sp\|P0AER0\|GLPF_ECOLI |
| 635_chromosome | glpF | *Phytobacter ursingii* | Pu-PT4d | JOCNOH_01249 | BAC0181\|glpF\|sp\|P0AER0\|GLPF_ECOLI | 92.308 | 78 | 6 | 0 | 1 | 78 | 1 | 78 | 2,22E-31 | 147 | 96 | BAC0181\|glpF\|sp\|P0AER0\|GLPF_ECOLI |
| 635_chromosome | ibpA | *Phytobacter ursingii* | Pu-PT4d | JOCNOH_00018 | BAC0194\|ibpA\|sp\|P0C054\|IBPA_ECOLI | 94.161 | 137 | 8 | 0 | 1 | 137 | 1 | 137 | 1.9e-95 | 266 | 100 | BAC0194\|ibpA\|sp\|P0C054\|IBPA_ECOLI |
| 635_chromosome | ibpB | *Phytobacter ursingii* | Pu-PT4d | JOCNOH_00019 | BAC0195\|ibpB\|sp\|P0C058\|IBPB_ECOLI | 80.986 | 142 | 27 | 0 | 1 | 142 | 1 | 142 | 5,01E-70 | 243 | 100 | BAC0195\|ibpB\|sp\|P0C058\|IBPB_ECOLI |
| 635_chromosome | iclR | *Phytobacter ursingii* | Pu-PT4d | JOCNOH_05534 | BAC0196\|iclR\|sp\|P16528\|ICLR_ECOLI | 87.226 | 274 | 35 | 0 | 1 | 274 | 1 | 274 | 0 | 495 | 99 | BAC0196\|iclR\|sp\|P16528\|ICLR_ECOLI |
| 635_chromosome | kexD | *Phytobacter ursingii* | Pu-PT4d | JOCNOH_02914 | BAC0492\|kexD\|tr\|A6TA71\|A6TA71_KLEP7 | 86.133 | 1024 | 142 | 0 | 1 | 1024 | 14 | 1037 | 0 | 1808 | 99 | BAC0492\|kexD\|tr\|A6TA71\|A6TA71_KLEP7 |
| 635_chromosome | kpnE | *Phytobacter ursingii* | Pu-PT4d | JOCNOH_03037 | BAC0476\|kpnE\|tr\|C4X7Z3\|C4X7Z3_KLEPN | 80 | 120 | 24 | 0 | 1 | 120 | 1 | 120 | 4.06e-64 | 186 | 100 | BAC0476\|kpnE\|tr\|C4X7Z3\|C4X7Z3_KLEPN |
| 635_chromosome | kpnF | *Phytobacter ursingii* | Pu-PT4d | JOCNOH_03038 | BAC0477\|kpnF\|tr\|C4X7Z4\|C4X7Z4_KLEPN | 82.569 | 109 | 19 | 0 | 1 | 109 | 1 | 109 | 3.55e-61 | 177 | 100 | BAC0477\|kpnF\|tr\|C4X7Z4\|C4X7Z4_KLEPN |
| 635_chromosome | kpnO | *Phytobacter ursingii* | Pu-PT4d | JOCNOH_02059 | BAC0529\|kpnO\|tr\|C4XBC3\|C4XBC3_KLEPN | 81.067 | 375 | 59 | 3 | 1 | 373 | 1 | 365 | 0 | 602 | 100 | BAC0529\|kpnO\|tr\|C4XBC3\|C4XBC3_KLEPN |
| 635_chromosome | marA | *Phytobacter ursingii* | Pu-PT4d | JOCNOH_03119 | BAC0560\|marA\|sp\|P0ACH5\|MARA_ECOLI | 92.126 | 127 | 10 | 0 | 1 | 127 | 1 | 127 | 2,63E-71 | 245 | 100 | BAC0560\|marA\|sp\|P0ACH5\|MARA_ECOLI |
| 635_chromosome | marR | *Phytobacter ursingii* | Pu-PT4d | JOCNOH_03120 | BAC0561\|marR\|sp\|P27245\|MARR_ECOLI | 87.5 | 144 | 18 | 0 | 11 | 154 | 1 | 144 | 5,68E-79 | 266 | 94 | BAC0561\|marR\|sp\|P27245\|MARR_ECOLI |
| 635_chromosome | mdfA/cmr | *Phytobacter ursingii* | Pu-PT4d | JOCNOH_04144 | BAC0208\|mdfA/cmr\|sp\|P0AEY8\|MDFA_ECO | 86.308 | 409 | 56 | 0 | 1 | 409 | 1 | 409 | 0 | 713 | 99 | BAC0208\|mdfA/cmr\|sp\|P0AEY8\|MDFA_ECOL |
| 635_chromosome | mdtB/yegN | *Phytobacter ursingii* | Pu-PT4d | JOCNOH_02170 | BAC0211\|mdtB/yegN\|sp\|P76398\|MDTB_EC | 89.904 | 1040 | 105 | 0 | 1 | 1040 | 1 | 1040 | 0 | 1832 | 100 | BAC0211\|mdtB/yegN\|sp\|P76398\|MDTB_ECO |
| 635_chromosome | mdtC/yegO | *Phytobacter ursingii* | Pu-PT4d | JOCNOH_02169 | BAC0212\|mdtC/yegO\|sp\|P76399\|MDTC_EC | 89.951 | 1025 | 103 | 0 | 1 | 1025 | 1 | 1025 | 0 | 1828 | 100 | BAC0212\|mdtC/yegO\|sp\|P76399\|MDTC_ECO |
| 635_chromosome | mdtG/yceE | *Phytobacter ursingii* | Pu-PT4d | JOCNOH_02522 | BAC0215\|mdtG/yceE\|sp\|P25744\|MDTG_EC | 84.328 | 402 | 60 | 1 | 2 | 403 | 5 | 403 | 0 | 660 | 98 | BAC0215\|mdtG/yceE\|sp\|P25744\|MDTG_ECO |
| 635_chromosome | mdtK/ydhE | *Phytobacter ursingii* | Pu-PT4d | JOCNOH_02816 | BAC0218\|mdtK/ydhE\|sp\|P37340\|MDTK_EC | 88.84 | 457 | 51 | 0 | 1 | 457 | 1 | 457 | 0 | 810 | 100 | BAC0218\|mdtK/ydhE\|sp\|P37340\|MDTK_ECO |
| 635_chromosome | mgtA | *Phytobacter ursingii* | Pu-PT4d | JOCNOH_05292 | BAC0087\|mgtA\|sp\|P0ABB8\|ATMA_ECOLI | 85.683 | 901 | 126 | 1 | 1 | 901 | 1 | 898 | 0 | 1607 | 100 | BAC0087\|mgtA\|sp\|P0ABB8\|ATMA_ECOLI |
| 635_chromosome | mntH/yfeP | *Phytobacter ursingii* | Pu-PT4d | JOCNOH_01910 | BAC0251\|mntH/yfeP\|sp\|P0A769\|MNTH_EC | 89.563 | 412 | 43 | 0 | 1 | 412 | 1 | 412 | 0 | 728 | 100 | BAC0251\|mntH/yfeP\|sp\|P0A769\|MNTH_ECO |
| 635_chromosome | mntP/yebN | *Phytobacter ursingii* | Pu-PT4d | JOCNOH_03795 | BAC0252\|mntP/yebN\|sp\|P76264\|MNTP_EC | 84.409 | 186 | 29 | 0 | 1 | 186 | 1 | 186 | 3,61E-100 | 323 | 99 | BAC0252\|mntP/yebN\|sp\|P76264\|MNTP_ECO |
| 635_chromosome | mntR | *Phytobacter ursingii* | Pu-PT4d | JOCNOH_04190 | BAC0253\|mntR\|sp\|P0A9F1\|MNTR_ECOLI | 88.235 | 153 | 17 | 1 | 1 | 152 | 1 | 153 | 2.04e-93 | 263 | 97 | BAC0253\|mntR\|sp\|P0A9F1\|MNTR_ECOLI |
| 635_chromosome | modA | *Phytobacter ursingii* | Pu-PT4d | JOCNOH_04247 | BAC0609\|modA\|sp\|P37329\|MODA_ECOLI | 84.314 | 255 | 40 | 0 | 1 | 255 | 1 | 255 | 2,11E-145 | 443 | 99 | BAC0609\|modA\|sp\|P37329\|MODA_ECOLI |
| 635_chromosome | modB | *Phytobacter ursingii* | Pu-PT4d | JOCNOH_04246 | BAC0610\|modB\|sp\|P0AF01\|MODB_ECOLI | 92.576 | 229 | 17 | 0 | 1 | 229 | 1 | 229 | 1,09E-125 | 391 | 100 | BAC0610\|modB\|sp\|P0AF01\|MODB_ECOLI |
| 635_chromosome | modC | *Phytobacter ursingii* | Pu-PT4d | JOCNOH_04245 | BAC0611\|modC\|sp\|P09833\|MODC_ECOLI | 86.648 | 352 | 47 | 0 | 1 | 352 | 1 | 352 | 0 | 590 | 100 | BAC0611\|modC\|sp\|P09833\|MODC_ECOLI |
| 635_chromosome | ncrA | *Phytobacter ursingii* | Pu-PT4d | JOCNOH_01118 | BAC0698\|ncrA\|tr\|Q1KLR2\|Q1KLR2_SERMA | 82.407 | 432 | 76 | 0 | 1 | 432 | 1 | 432 | 0 | 718 | 100 | BAC0698\|ncrA\|tr\|Q1KLR2\|Q1KLR2_SERMA |
| 635_chromosome | ncrC | *Phytobacter ursingii* | Pu-PT4d | JOCNOH_01120 | BAC0265\|ncrC\|tr\|D5CKG5\|D5CKG5_ENTCC | 86.649 | 382 | 43 | 2 | 1 | 382 | 1 | 374 | 0 | 683 | 99 | BAC0265\|ncrC\|tr\|D5CKG5\|D5CKG5_ENTCC |

| | | | | | | | | | | | | | | | | | | |
|---|---|---|---|---|---|---|---|---|---|---|---|---|---|---|---|---|---|---|
| 635_chromosome | nfsA | *Phytobacter ursingii* | Pu-PT4d | | JOCNOH_04131 | BAC0540\|nfsA\|sp\|P17117\|NFSA_ECOLI | 82.083 | 240 | 43 | 0 | 1 | 240 | 1 | 240 | 1,55E-129 | 402 | 100 | BAC0540\|nfsA\|sp\|P17117\|NFSA_ECOLI |
| 635_chromosome | nikA | *Phytobacter ursingii* | Pu-PT4d | | JOCNOH_00380 | BAC0270\|nikA\|sp\|P33590\|NIKA_ECOLI | 81.071 | 523 | 99 | 0 | 1 | 523 | 2 | 524 | 0 | 896 | 100 | BAC0270\|nikA\|sp\|P33590\|NIKA_ECOLI |
| 635_chromosome | nikB | *Phytobacter ursingii* | Pu-PT4d | | JOCNOH_00379 | BAC0271\|nikB\|sp\|P33591\|NIKB_ECOLI | 83.758 | 314 | 51 | 0 | 1 | 314 | 1 | 314 | 0 | 548 | 100 | BAC0271\|nikB\|sp\|P33591\|NIKB_ECOLI |
| 635_chromosome | nikC | *Phytobacter ursingii* | Pu-PT4d | | JOCNOH_00378 | BAC0272\|nikC\|sp\|P0AFA9\|NIKC_ECOLI | 84.477 | 277 | 43 | 0 | 1 | 277 | 1 | 277 | 2,11E-146 | 447 | 100 | BAC0272\|nikC\|sp\|P0AFA9\|NIKC_ECOLI |
| 635_chromosome | nikR | *Phytobacter ursingii* | Pu-PT4d | | JOCNOH_00375 | BAC0275\|nikR\|sp\|P0A6Z6\|NIKR_ECOLI | 85.606 | 132 | 19 | 0 | 1 | 132 | 1 | 132 | 6.87e-72 | 207 | 89 | BAC0275\|nikR\|sp\|P0A6Z6\|NIKR_ECOLI |
| 635_chromosome | nirB | *Phytobacter ursingii* | Pu-PT4d | | JOCNOH_01119 | BAC0277\|nirB\|tr\|Q6RUG2\|Q6RUG2_KLEOX | 85.393 | 89 | 13 | 0 | 1 | 89 | 1 | 89 | 6,43E-39 | 158 | 100 | BAC0277\|nirB\|tr\|Q6RUG2\|Q6RUG2_KLEOX |
| 635_chromosome | ostA/lptD | *Phytobacter ursingii* | Pu-PT4d | | JOCNOH_05090 | BAC0296\|ostA/lptD\|sp\|P31554\|LPTD_ECOLI | 82.015 | 784 | 137 | 3 | 9 | 788 | 1 | 784 | 0 | 1363 | 99 | BAC0296\|ostA/lptD\|sp\|P31554\|LPTD_ECOLI |
| 635_chromosome | oxyRkp | *Phytobacter ursingii* | Pu-PT4d | | JOCNOH_00681 | BAC0536\|oxyRkp\|tr\|C4WZN6\|C4WZN6_KLE | 97.705 | 305 | 7 | 0 | 1 | 305 | 1 | 305 | 0 | 611 | 100 | BAC0536\|oxyRkp\|tr\|C4WZN6\|C4WZN6_KLEP |
| 635_chromosome | phoB | *Phytobacter ursingii* | Pu-PT4d | | JOCNOH_02659 | BAC0530\|phoB\|tr\|C4X6T6\|C4X6T6_KLEPN | 90.541 | 222 | 21 | 0 | 1 | 222 | 15 | 236 | 3,08E-135 | 415 | 99 | BAC0530\|phoB\|tr\|C4X6T6\|C4X6T6_KLEPN |
| 635_chromosome | phoR | *Phytobacter ursingii* | Pu-PT4d | | JOCNOH_02658 | BAC0531\|phoR\|tr\|C4X6T5\|C4X6T5_KLEPN | 81.172 | 478 | 89 | 1 | 1 | 477 | 5 | 482 | 0 | 823 | 99 | BAC0531\|phoR\|tr\|C4X6T5\|C4X6T5_KLEPN |
| 635_chromosome | pitA | *Phytobacter ursingii* | Pu-PT4d | | JOCNOH_00346 | BAC0312\|pitA\|sp\|P0AFJ7\|PITA_ECOLI | 85.772 | 499 | 70 | 1 | 1 | 498 | 1 | 499 | 0 | 848 | 100 | BAC0312\|pitA\|sp\|P0AFJ7\|PITA_ECOLI |
| 635_chromosome | pstA | *Phytobacter ursingii* | Pu-PT4d | | JOCNOH_05578 | BAC0315\|pstA\|sp\|P07654\|PSTA_ECOLI | 91.186 | 295 | 26 | 0 | 1 | 295 | 1 | 295 | 0 | 541 | 100 | BAC0315\|pstA\|sp\|P07654\|PSTA_ECOLI |
| 635_chromosome | pstB | *Phytobacter ursingii* | Pu-PT4d | | JOCNOH_05579 | BAC0316\|pstB\|sp\|P0AAH0\|PSTB_ECOLI | 97.276 | 257 | 7 | 0 | 1 | 257 | 1 | 257 | 0 | 526 | 100 | BAC0316\|pstB\|sp\|P0AAH0\|PSTB_ECOLI |
| 635_chromosome | pstC | *Phytobacter ursingii* | Pu-PT4d | | JOCNOH_05577 | BAC0317\|pstC\|sp\|P0AGH8\|PSTC_ECOLI | 94.671 | 319 | 17 | 0 | 1 | 319 | 1 | 319 | 0 | 593 | 100 | BAC0317\|pstC\|sp\|P0AGH8\|PSTC_ECOLI |
| 635_chromosome | pstS | *Phytobacter ursingii* | Pu-PT4d | | JOCNOH_05576 | BAC0318\|pstS\|sp\|P0AG82\|PSTS_ECOLI | 87.861 | 346 | 42 | 0 | 1 | 346 | 1 | 346 | 0 | 602 | 100 | BAC0318\|pstS\|sp\|P0AG82\|PSTS_ECOLI |
| 635_chromosome | rcnR/yohL | *Phytobacter ursingii* | Pu-PT4d | | JOCNOH_01753 | BAC0332\|rcnR/yohL\|sp\|P64530\|RCNR_ECO | 87.778 | 90 | 11 | 0 | 1 | 90 | 1 | 90 | 2,35E-39 | 161 | 100 | BAC0332\|rcnR/yohL\|sp\|P64530\|RCNR_ECOL |
| 635_chromosome | robA | *Phytobacter ursingii* | Pu-PT4d | | JOCNOH_05153 | BAC0334\|robA\|sp\|P0ACI0\|ROB_ECOLI | 82.007 | 289 | 52 | 0 | 1 | 289 | 1 | 289 | 0 | 498 | 100 | BAC0334\|robA\|sp\|P0ACI0\|ROB_ECOLI |
| 635_chromosome | rpoS | *Phytobacter ursingii* | Pu-PT4d | | JOCNOH_01536 | BAC0335\|rpoS\|sp\|P35540\|RPOS_SHIFL | 98.788 | 330 | 4 | 0 | 1 | 330 | 1 | 330 | 0 | 652 | 100 | BAC0335\|rpoS\|sp\|P35540\|RPOS_SHIFL |
| 635_chromosome | smdA | *Phytobacter ursingii* | Pu-PT4d | | JOCNOH_04697 | BAC0353\|smdA\|tr\|A7VN01\|A7VN01_SERMA | 81.431 | 587 | 109 | 0 | 1 | 587 | 1 | 587 | 0 | 954 | 100 | BAC0353\|smdA\|tr\|A7VN01\|A7VN01_SERMA |
| 635_chromosome | sodA | *Phytobacter ursingii* | Pu-PT4d | | JOCNOH_00630 | BAC0368\|sodA\|sp\|P00448\|SODM_ECOLI | 97.087 | 206 | 6 | 0 | 1 | 206 | 1 | 206 | 1,32E-136 | 417 | 100 | BAC0368\|sodA\|sp\|P00448\|SODM_ECOLI |
| 635_chromosome | sodB | *Phytobacter ursingii* | Pu-PT4d | | JOCNOH_02828 | BAC0707\|sodB\|sp\|P0AGD3\|SODF_ECOLI | 90.674 | 193 | 18 | 0 | 1 | 193 | 1 | 193 | 4.61e-133 | 366 | 100 | BAC0707\|sodB\|sp\|P0AGD3\|SODF_ECOLI |
| 635_chromosome | soxR | *Phytobacter ursingii* | Pu-PT4d | | JOCNOH_05466 | BAC0370\|soxR\|sp\|P0ACS2\|SOXR_ECOLI | 90.132 | 152 | 15 | 0 | 1 | 152 | 1 | 152 | 3.24e-102 | 285 | 100 | BAC0370\|soxR\|sp\|P0ACS2\|SOXR_ECOLI |
| 635_chromosome | soxS | *Phytobacter ursingii* | Pu-PT4d | | JOCNOH_05467 | BAC0371\|soxS\|sp\|P0A9E2\|SOXS_ECOLI | 90.476 | 105 | 10 | 0 | 1 | 105 | 1 | 105 | 4.9e-69 | 197 | 98 | BAC0371\|soxS\|sp\|P0A9E2\|SOXS_ECOLI |
| 635_chromosome | sugE | *Phytobacter ursingii* | Pu-PT4d | | JOCNOH_05407 | BAC0378\|sugE\|sp\|P69937\|SUGE_ECOLI | 87.5 | 104 | 13 | 0 | 1 | 104 | 1 | 104 | 2.53e-59 | 172 | 99 | BAC0378\|sugE\|sp\|P69937\|SUGE_ECOLI |
| 635_chromosome | tolC | *Phytobacter ursingii* | Pu-PT4d | | JOCNOH_01167 | BAC0393\|tolC\|sp\|P02930\|TOLC_ECOLI | 86.777 | 484 | 60 | 2 | 1 | 480 | 1 | 484 | 0 | 823 | 99 | BAC0393\|tolC\|sp\|P02930\|TOLC_ECOLI |
| 635_chromosome | ychH | *Phytobacter ursingii* | Pu-PT4d | | JOCNOH_03543 | BAC0434\|ychH\|sp\|P0AB49\|YCHH_ECOLI | 86.957 | 92 | 11 | 1 | 1 | 91 | 1 | 92 | 1,89E-30 | 139 | 100 | BAC0434\|ychH\|sp\|P0AB49\|YCHH_ECOLI |
| 635_chromosome | yieF | *Phytobacter ursingii* | Pu-PT4d | | JOCNOH_05585 | BAC0541\|yieF\|sp\|P0AGE6\|YIEF_ECOLI | 83.422 | 187 | 31 | 0 | 1 | 187 | 1 | 187 | 8,88E-103 | 327 | 99 | BAC0541\|yieF\|sp\|P0AGE6\|YIEF_ECOLI |
| 635_chromosome | zntR/yhdM | *Phytobacter ursingii* | Pu-PT4d | | JOCNOH_00834 | BAC0462\|zntR/yhdM\|sp\|P0ACS5\|ZNTR_ECO | 86.429 | 140 | 19 | 0 | 1 | 140 | 1 | 140 | 8.27e-91 | 255 | 99 | BAC0462\|zntR/yhdM\|sp\|P0ACS5\|ZNTR_ECO |
| 635_chromosome | znuB/yebI | *Phytobacter ursingii* | Pu-PT4d | | JOCNOH_03839 | BAC0464\|znuB/yebI\|sp\|P39832\|ZNUB_ECOL | 92.337 | 261 | 20 | 0 | 1 | 261 | 1 | 261 | 7,69E-158 | 475 | 100 | BAC0464\|znuB/yebI\|sp\|P39832\|ZNUB_ECOLI |
| 635_chromosome | znuC/yebM | *Phytobacter ursingii* | Pu-PT4d | | JOCNOH_03838 | BAC0465\|znuC/yebM\|sp\|P0A9X1\|ZNUC_EC | 88 | 250 | 30 | 0 | 1 | 250 | 1 | 250 | 6,78E-149 | 449 | 99 | BAC0465\|znuC/yebM\|sp\|P0A9X1\|ZNUC_ECO |
| 635_chromosome | zraR/hydH | *Phytobacter ursingii* | Pu-PT4d | | JOCNOH_00557 | BAC0467\|zraR/hydH\|sp\|P14375\|ZRAR_ECO | 82.432 | 444 | 74 | 2 | 1 | 443 | 1 | 441 | 0 | 736 | 100 | BAC0467\|zraR/hydH\|sp\|P14375\|ZRAR_ECOL |
| 635_chromosome | zupT/ygiE | *Phytobacter ursingii* | Pu-PT4d | | JOCNOH_01163 | BAC0469\|zupT/ygiE\|sp\|P0A8H3\|ZUPT_ECO | 88.803 | 259 | 27 | 1 | 1 | 259 | 1 | 257 | 1,59E-140 | 431 | 100 | BAC0469\|zupT/ygiE\|sp\|P0A8H3\|ZUPT_ECOL |
| 635_chromosome | zur/yjbK | *Phytobacter ursingii* | Pu-PT4d | | JOCNOH_05484 | BAC0470\|zur/yjbK\|sp\|P0AC51\|ZUR_ECOLI | 88.304 | 171 | 20 | 0 | 1 | 171 | 1 | 171 | 1.9e-114 | 317 | 100 | BAC0470\|zur/yjbK\|sp\|P0AC51\|ZUR_ECOLI |
| 635_plasmid_AA739 | arsB | *Phytobacter ursingii* | Pu-PT4d | 48 | DCPHDL_0344 | BAC0576\|arsB\|sp\|P52146\|ARSB2_ECOLX | 86.48 | 429 | 58 | 0 | 1 | 429 | 1 | 429 | 0 | 738 | 100 | BAC0576\|arsB\|sp\|P52146\|ARSB2_ECOLX |
| 635_plasmid_AA739 | arsC | *Phytobacter ursingii* | Pu-PT4d | 48 | DCPHDL_0343 | sp\|P0AB96\|ARSC_ECOLI | 88.652 | 141 | 16 | 0 | 1 | 141 | 1 | 141 | 2.11e-94 | 264 | 100 | sp\|P0AB96\|ARSC_ECOLI |
| 635_plasmid_AA739 | arsH | *Phytobacter ursingii* | Pu-PT4d | 48 | DCPHDL_0346 | BAC0034\|arsH\|tr\|E8PS81\|E8PS81_YERPE | 83.761 | 234 | 36 | 1 | 1 | 234 | 1 | 232 | 1,12E-132 | 409 | 100 | BAC0034\|arsH\|tr\|E8PS81\|E8PS81_YERPE |
| 635_plasmid_AA739 | arsR | *Phytobacter ursingii* | Pu-PT4d | 48 | DCPHDL_0345 | BAC0588\|arsR\|tr\|P74986\|P74986_YEREN | 84.27 | 89 | 14 | 0 | 1 | 89 | 1 | 89 | 1,18E-39 | 164 | 84 | BAC0588\|arsR\|tr\|P74986\|P74986_YEREN |
| 635_plasmid_AA739 | merA | *Phytobacter ursingii* | Pu-PT4d | 48 | DCPHDL_0283 | sp\|P94702\|MERA_ENTAG | 99.643 | 561 | 2 | 0 | 1 | 561 | 1 | 561 | 0 | 1133 | 100 | sp\|P94702\|MERA_ENTAG |
| 635_plasmid_AA739 | merC | *Phytobacter ursingii* | Pu-PT4d | 48 | DCPHDL_0282 | BAC0664\|merC\|tr\|O66048\|O66048_PSEST | 80.142 | 141 | 28 | 0 | 1 | 141 | 1 | 141 | 2,01E-63 | 226 | 100 | BAC0664\|merC\|tr\|O66048\|O66048_PSEST |
| 635_plasmid_AA739 | merD | *Phytobacter ursingii* | Pu-PT4d | 48 | DCPHDL_0284 | sp\|P0A2Q7\|MERD_ENTAG | 100 | 121 | 0 | 0 | 1 | 121 | 1 | 121 | 1.72e-83 | 235 | 100 | sp\|P0A2Q7\|MERD_ENTAG |
| 635_plasmid_AA739 | merE | *Phytobacter ursingii* | Pu-PT4d | 48 | DCPHDL_0285 | BAC0672\|merE\|tr\|Q79BE4\|Q79BE4_PSEST | 96.154 | 78 | 3 | 0 | 1 | 78 | 1 | 78 | 2,00E-51 | 150 | 100 | BAC0672\|merE\|tr\|Q79BE4\|Q79BE4_PSEST |
| 635_plasmid_AA739 | merP | *Phytobacter ursingii* | Pu-PT4d | 48 | DCPHDL_0281 | sp\|P0A218\|MERP_ENTCL | 100 | 91 | 0 | 0 | 1 | 91 | 1 | 91 | 9,90E-49 | 182 | 100 | sp\|P0A218\|MERP_ENTCL |
| 635_plasmid_AA739 | merR | *Phytobacter ursingii* | Pu-PT4d | 48 | DCPHDL_0279 | BAC0689\|merR\|tr\|Q934S8\|Q934S8_THIFE | 88.742 | 151 | 17 | 0 | 1 | 151 | 1 | 151 | 1.76e-98 | 275 | 100 | BAC0689\|merR\|tr\|Q934S8\|Q934S8_THIFE |
| 635_plasmid_AA739 | merT | *Phytobacter ursingii* | Pu-PT4d | 48 | DCPHDL_0280 | sp\|P94700\|MERT_ENTAG | 100 | 120 | 0 | 0 | 2 | 121 | 7 | 126 | 2.75e-84 | 237 | 99 | sp\|P94700\|MERT_ENTAG |
| 635_plasmid_AA739 | pcoE | *Phytobacter ursingii* | Pu-PT4d | 48 | DCPHDL_0322 | BAC0307\|pcoE\|sp\|Q47459\|PCOE_ECOLX | 91.667 | 144 | 12 | 0 | 1 | 144 | 1 | 144 | 2.98e-86 | 244 | 100 | BAC0307\|pcoE\|sp\|Q47459\|PCOE_ECOLX |
| 635_plasmid_AA739 | pcoS | *Phytobacter ursingii* | Pu-PT4d | 48 | DCPHDL_0321 | BAC0309\|pcoS\|sp\|Q47457\|PCOS_ECOLX | 97.681 | 345 | 8 | 0 | 1 | 345 | 122 | 466 | 0 | 696 | 100 | BAC0309\|pcoS\|sp\|Q47457\|PCOS_ECOLX |
| 635_plasmid_AA739 | qacEdelta1 | *Phytobacter ursingii* | Pu-PT4d | 48 | DCPHDL_0256 | BAC0323\|qacEdelta1\|tr\|Q7BQY4\|Q7BQY4_P | 100 | 115 | 0 | 0 | 1 | 115 | 1 | 115 | 2,07E-61 | 219 | 100 | BAC0323\|qacEdelta1\|tr\|Q7BQY4\|Q7BQY4_PS |
| 635_plasmid_AA739 | rcnR/yohL | *Phytobacter ursingii* | Pu-PT4d | 48 | DCPHDL_0324 | BAC0332\|rcnR/yohL\|sp\|P64530\|RCNR_ECO | 92.222 | 90 | 7 | 0 | 1 | 90 | 1 | 90 | 1,14E-41 | 167 | 100 | BAC0332\|rcnR/yohL\|sp\|P64530\|RCNR_ECOL |
| 635_plasmid_AA739 | terC | *Phytobacter ursingii* | Pu-PT4d | 48 | DCPHDL_0184 | BAC0388\|terC\|sp\|P18780\|TERC_ALCSP | 87.33 | 221 | 28 | 0 | 1 | 221 | 1 | 221 | 1.19e-143 | 400 | 97 | BAC0388\|terC\|sp\|P18780\|TERC_ALCSP |
| 635_plasmid_AA739 | terC | *Phytobacter ursingii* | Pu-PT4d | 48 | DCPHDL_0185 | BAC0388\|terC\|sp\|P18780\|TERC_ALCSP | 91.111 | 135 | 12 | 0 | 2 | 136 | 212 | 346 | 3,05E-66 | 240 | 99 | BAC0388\|terC\|sp\|P18780\|TERC_ALCSP |
| 635_plasmid_AA739 | terD | *Phytobacter ursingii* | Pu-PT4d | 48 | DCPHDL_0186 | BAC0389\|terD\|sp\|P18781\|TERD_ALCSP | 95.312 | 192 | 9 | 0 | 1 | 192 | 1 | 192 | 2.83e-136 | 374 | 100 | BAC0389\|terD\|sp\|P18781\|TERD_ALCSP |
| 635_plasmid_AA739 | terE | *Phytobacter ursingii* | Pu-PT4d | 48 | DCPHDL_0187 | BAC0390\|terE\|sp\|P18782\|TERE_ALCSP | 88.482 | 191 | 22 | 0 | 1 | 191 | 1 | 191 | 1,08E-113 | 357 | 100 | BAC0390\|terE\|sp\|P18782\|TERE_ALCSP |
| 635_plasmid_AA739 | terW | *Phytobacter ursingii* | Pu-PT4d | 48 | DCPHDL_0174 | BAC0391\|terW\|sp\|P75010\|TERW_SERMA | 100 | 155 | 0 | 0 | 1 | 155 | 1 | 155 | 3,37E-96 | 310 | 100 | BAC0391\|terW\|sp\|P75010\|TERW_SERMA |
| 635_plasmid_AA739 | terZ | *Phytobacter ursingii* | Pu-PT4d | 48 | DCPHDL_0181 | BAC0392\|terZ\|sp\|Q52353\|TERZ_SERMA | 100 | 193 | 0 | 0 | 1 | 193 | 1 | 193 | 3,72E-128 | 394 | 100 | BAC0392\|terZ\|sp\|Q52353\|TERZ_SERMA |
| 635_plasmid_AA831 | arsA | *Phytobacter ursingii* | Pu-PT4d | 9 | EHEKLO_0131 | BAC0030\|arsA\|sp\|P52145\|ARSA2_ECOLX | 99.142 | 583 | 5 | 0 | 1 | 583 | 1 | 583 | 0 | 1181 | 100 | BAC0030\|arsA\|sp\|P52145\|ARSA2_ECOLX |
| 635_plasmid_AA831 | arsB | *Phytobacter ursingii* | Pu-PT4d | 9 | EHEKLO_0132 | BAC0576\|arsB\|sp\|P52146\|ARSB2_ECOLX | 99.534 | 429 | 2 | 0 | 1 | 429 | 1 | 429 | 0 | 822 | 100 | BAC0576\|arsB\|sp\|P52146\|ARSB2_ECOLX |
| 635_plasmid_AA831 | arsC | *Phytobacter ursingii* | Pu-PT4d | 9 | EHEKLO_0133 | BAC0583\|arsC\|sp\|P52147\|ARSC2_ECOLX | 99.291 | 141 | 1 | 0 | 1 | 141 | 1 | 141 | 1.43e-102 | 285 | 100 | BAC0583\|arsC\|sp\|P52147\|ARSC2_ECOLX |
| 635_plasmid_AA831 | arsD | *Phytobacter ursingii* | Pu-PT4d | 9 | EHEKLO_0130 | BAC0587\|arsD\|sp\|P52148\|ARSD2_ECOLX | 98.333 | 120 | 2 | 0 | 1 | 120 | 1 | 120 | 1,76E-71 | 245 | 100 | BAC0587\|arsD\|sp\|P52148\|ARSD2_ECOLX |
| 635_plasmid_AA831 | arsR | *Phytobacter ursingii* | Pu-PT4d | 9 | EHEKLO_0129 | BAC0591\|arsR\|sp\|P52144\|ARSR2_ECOLX | 100 | 117 | 0 | 0 | 1 | 117 | 1 | 117 | 2.09e-84 | 237 | 100 | BAC0591\|arsR\|sp\|P52144\|ARSR2_ECOLX |
| 635_plasmid_AA831 | merA | *Phytobacter ursingii* | Pu-PT4d | 9 | EHEKLO_0111 | sp\|P94702\|MERA_ENTAG | 99.643 | 561 | 2 | 0 | 1 | 561 | 1 | 561 | 0 | 1133 | 100 | sp\|P94702\|MERA_ENTAG |
| 635_plasmid_AA831 | merA | *Phytobacter ursingii* | Pu-PT4d | 9 | EHEKLO_0273 | sp\|P94702\|MERA_ENTAG | 99.643 | 561 | 2 | 0 | 1 | 561 | 1 | 561 | 0 | 1133 | 100 | sp\|P94702\|MERA_ENTAG |
| 635_plasmid_AA831 | merC | *Phytobacter ursingii* | Pu-PT4d | 9 | EHEKLO_0110 | BAC0664\|merC\|tr\|O66048\|O66048_PSEST | 80.142 | 141 | 28 | 0 | 1 | 141 | 1 | 141 | 2,01E-63 | 226 | 100 | BAC0664\|merC\|tr\|O66048\|O66048_PSEST |
| 635_plasmid_AA831 | merC | *Phytobacter ursingii* | Pu-PT4d | 9 | EHEKLO_0272 | BAC0664\|merC\|tr\|O66048\|O66048_PSEST | 80.142 | 141 | 28 | 0 | 1 | 141 | 1 | 141 | 2,01E-63 | 226 | 100 | BAC0664\|merC\|tr\|O66048\|O66048_PSEST |
| 635_plasmid_AA831 | merD | *Phytobacter ursingii* | Pu-PT4d | 9 | EHEKLO_0112 | sp\|P0A2Q7\|MERD_ENTAG | 100 | 121 | 0 | 0 | 1 | 121 | 1 | 121 | 1.72e-83 | 235 | 100 | sp\|P0A2Q7\|MERD_ENTAG |
| 635_plasmid_AA831 | merD | *Phytobacter ursingii* | Pu-PT4d | 9 | EHEKLO_0274 | BAC0665\|merD\|tr\|O66022\|O66022_PSEST | 100 | 33 | 0 | 0 | 1 | 33 | 1 | 33 | 2.94e-18 | 66.2 | 100 | BAC0665\|merD\|tr\|O66022\|O66022_PSEST |
| 635_plasmid_AA831 | merE | *Phytobacter ursingii* | Pu-PT4d | 9 | EHEKLO_0113 | BAC0672\|merE\|tr\|Q79BE4\|Q79BE4_PSEST | 96.154 | 78 | 3 | 0 | 1 | 78 | 1 | 78 | 2,00E-51 | 150 | 100 | BAC0672\|merE\|tr\|Q79BE4\|Q79BE4_PSEST |
| 635_plasmid_AA831 | merP | *Phytobacter ursingii* | Pu-PT4d | 9 | EHEKLO_0109 | sp\|P0A218\|MERP_ENTCL | 100 | 91 | 0 | 0 | 1 | 91 | 1 | 91 | 9,90E-49 | 182 | 100 | sp\|P0A218\|MERP_ENTCL |
| 635_plasmid_AA831 | merP | *Phytobacter ursingii* | Pu-PT4d | 9 | EHEKLO_0271 | sp\|P0A218\|MERP_ENTCL | 100 | 91 | 0 | 0 | 1 | 91 | 1 | 91 | 9,90E-49 | 182 | 100 | sp\|P0A218\|MERP_ENTCL |
| 635_plasmid_AA831 | merR | *Phytobacter ursingii* | Pu-PT4d | 9 | EHEKLO_0107 | BAC0689\|merR\|tr\|Q934S8\|Q934S8_THIFE | 88.742 | 151 | 17 | 0 | 1 | 151 | 1 | 151 | 1.76e-98 | 275 | 100 | BAC0689\|merR\|tr\|Q934S8\|Q934S8_THIFE |
| 635_plasmid_AA831 | merR | *Phytobacter ursingii* | Pu-PT4d | 9 | EHEKLO_0269 | BAC0689\|merR\|tr\|Q934S8\|Q934S8_THIFE | 88.742 | 151 | 17 | 0 | 1 | 151 | 1 | 151 | 1.76e-98 | 275 | 100 | BAC0689\|merR\|tr\|Q934S8\|Q934S8_THIFE |
| 635_plasmid_AA831 | merT | *Phytobacter ursingii* | Pu-PT4d | 9 | EHEKLO_0108 | sp\|P94700\|MERT_ENTAG | 100 | 120 | 0 | 0 | 2 | 121 | 7 | 126 | 2.75e-84 | 237 | 99 | sp\|P94700\|MERT_ENTAG |
| 635_plasmid_AA831 | merT | *Phytobacter ursingii* | Pu-PT4d | 9 | EHEKLO_0270 | sp\|P94700\|MERT_ENTAG | 100 | 120 | 0 | 0 | 2 | 121 | 7 | 126 | 2.75e-84 | 237 | 99 | sp\|P94700\|MERT_ENTAG |
| 635_plasmid_AA831 | pcoA | *Phytobacter ursingii* | Pu-PT4d | 9 | EHEKLO_0019 | BAC0303\|pcoA\|sp\|Q47452\|PCOA_ECOLX | 97.08 | 137 | 4 | 0 | 1 | 137 | 426 | 562 | 1.44e-93 | 277 | 99 | BAC0303\|pcoA\|sp\|Q47452\|PCOA_ECOLX |
| 635_plasmid_AA831 | pcoA | *Phytobacter ursingii* | Pu-PT4d | 9 | EHEKLO_0021 | BAC0303\|pcoA\|sp\|Q47452\|PCOA_ECOLX | 97.222 | 216 | 6 | 0 | 1 | 216 | 110 | 325 | 4.09e-156 | 441 | 100 | BAC0303\|pcoA\|sp\|Q47452\|PCOA_ECOLX |
| 635_plasmid_AA831 | pcoA | *Phytobacter ursingii* | Pu-PT4d | 9 | EHEKLO_0193 | BAC0303\|pcoA\|sp\|Q47452\|PCOA_ECOLX | 100 | 605 | 0 | 0 | 1 | 605 | 1 | 605 | 0 | 1255 | 100 | BAC0303\|pcoA\|sp\|Q47452\|PCOA_ECOLX |
| 635_plasmid_AA831 | pcoB | *Phytobacter ursingii* | Pu-PT4d | 9 | EHEKLO_0018 | BAC0304\|pcoB\|sp\|Q47453\|PCOB_ECOLX | 97.11 | 173 | 5 | 0 | 1 | 173 | 11 | 183 | 1.93e-124 | 347 | 100 | BAC0304\|pcoB\|sp\|Q47453\|PCOB_ECOLX |
| 635_plasmid_AA831 | pcoB | *Phytobacter ursingii* | Pu-PT4d | 9 | EHEKLO_0192 | BAC0304\|pcoB\|sp\|Q47453\|PCOB_ECOLX | 99.662 | 296 | 1 | 0 | 1 | 296 | 1 | 296 | 0 | 607 | 100 | BAC0304\|pcoB\|sp\|Q47453\|PCOB_ECOLX |
| 635_plasmid_AA831 | pcoC | *Phytobacter ursingii* | Pu-PT4d | 9 | EHEKLO_0017 | BAC0305\|pcoC\|sp\|Q47454\|PCOC_ECOLX | 100 | 126 | 0 | 0 | 1 | 126 | 1 | 126 | 1,04E-75 | 256 | 100 | BAC0305\|pcoC\|sp\|Q47454\|PCOC_ECOLX |
| 635_plasmid_AA831 | pcoC | *Phytobacter ursingii* | Pu-PT4d | 9 | EHEKLO_0191 | BAC0305\|pcoC\|sp\|Q47454\|PCOC_ECOLX | 100 | 126 | 0 | 0 | 1 | 126 | 1 | 126 | 1,04E-75 | 256 | 100 | BAC0305\|pcoC\|sp\|Q47454\|PCOC_ECOLX |
| 635_plasmid_AA831 | pcoD | *Phytobacter ursingii* | Pu-PT4d | 9 | EHEKLO_0016 | BAC0306\|pcoD\|sp\|Q47455\|PCOD_ECOLX | 100 | 240 | 0 | 0 | 1 | 240 | 70 | 309 | 7,63E-159 | 476 | 100 | BAC0306\|pcoD\|sp\|Q47455\|PCOD_ECOLX |
| 635_plasmid_AA831 | pcoD | *Phytobacter ursingii* | Pu-PT4d | 9 | EHEKLO_0190 | BAC0306\|pcoD\|sp\|Q47455\|PCOD_ECOLX | 100 | 304 | 0 | 0 | 1 | 304 | 6 | 309 | 0 | 602 | 100 | BAC0306\|pcoD\|sp\|Q47455\|PCOD_ECOLX |
| 635_plasmid_AA831 | pcoE | *Phytobacter ursingii* | Pu-PT4d | 9 | EHEKLO_0010 | BAC0307\|pcoE\|sp\|Q47459\|PCOE_ECOLX | 86.813 | 91 | 12 | 0 | 1 | 91 | 54 | 144 | 4.95e-53 | 157 | 100 | BAC0307\|pcoE\|sp\|Q47459\|PCOE_ECOLX |
| 635_plasmid_AA831 | pcoE | *Phytobacter ursingii* | Pu-PT4d | 9 | EHEKLO_0011 | BAC0307\|pcoE\|sp\|Q47459\|PCOE_ECOLX | 96.226 | 53 | 2 | 0 | 1 | 53 | 1 | 53 | 6,60E-16 | 100 | 100 | BAC0307\|pcoE\|sp\|Q47459\|PCOE_ECOLX |
| 635_plasmid_AA831 | pcoE | *Phytobacter ursingii* | Pu-PT4d | 9 | EHEKLO_0187 | BAC0307\|pcoE\|sp\|Q47459\|PCOE_ECOLX | 90.972 | 144 | 13 | 0 | 1 | 144 | 1 | 144 | 1.94e-83 | 237 | 100 | BAC0307\|pcoE\|sp\|Q47459\|PCOE_ECOLX |
| 635_plasmid_AA831 | pcoR | *Phytobacter ursingii* | Pu-PT4d | 9 | EHEKLO_0015 | BAC0308\|pcoR\|sp\|Q47456\|PCOR_ECOLX | 99.057 | 106 | 1 | 0 | 1 | 106 | 1 | 106 | 1,78E-58 | 216 | 95 | BAC0308\|pcoR\|sp\|Q47456\|PCOR_ECOLX |
| 635_plasmid_AA831 | pcoR | *Phytobacter ursingii* | Pu-PT4d | 9 | EHEKLO_0189 | BAC0308\|pcoR\|sp\|Q47456\|PCOR_ECOLX | 100 | 226 | 0 | 0 | 1 | 226 | 1 | 226 | 6,75E-153 | 457 | 100 | BAC0308\|pcoR\|sp\|Q47456\|PCOR_ECOLX |
| 635_plasmid_AA831 | pcoS | *Phytobacter ursingii* | Pu-PT4d | 9 | EHEKLO_0012 | BAC0309\|pcoS\|sp\|Q47457\|PCOS_ECOLX | 99.5 | 200 | 1 | 0 | 1 | 200 | 267 | 466 | 5.38e-147 | 412 | 100 | BAC0309\|pcoS\|sp\|Q47457\|PCOS_ECOLX |
| 635_plasmid_AA831 | pcoS | *Phytobacter ursingii* | Pu-PT4d | 9 | EHEKLO_0013 | BAC0309\|pcoS\|sp\|Q47457\|PCOS_ECOLX | 96.804 | 219 | 7 | 0 | 1 | 219 | 19 | 237 | 7.15e-156 | 437 | 89 | BAC0309\|pcoS\|sp\|Q47457\|PCOS_ECOLX |
| 635_plasmid_AA831 | pcoS | *Phytobacter ursingii* | Pu-PT4d | 9 | EHEKLO_0188 | BAC0309\|pcoS\|sp\|Q47457\|PCOS_ECOLX | 98.69 | 458 | 6 | 0 | 1 | 458 | 1 | 458 | 0 | 929 | 92 | BAC0309\|pcoS\|sp\|Q47457\|PCOS_ECOLX |
| 635_plasmid_AA831 | silA | *Phytobacter ursingii* | Pu-PT4d | 9 | EHEKLO_0030 | BAC0341\|silA\|sp\|Q9ZHC9\|SILA_SALTM | 98.879 | 981 | 11 | 0 | 1 | 981 | 1 | 981 | 0 | 1965 | 94 | BAC0341\|silA\|sp\|Q9ZHC9\|SILA_SALTM |
| 635_plasmid_AA831 | silA | *Phytobacter ursingii* | Pu-PT4d | 9 | EHEKLO_0200 | BAC0341\|silA\|sp\|Q9ZHC9\|SILA_SALTM | 99.141 | 1048 | 9 | 0 | 1 | 1048 | 1 | 1048 | 0 | 2103 | 100 | BAC0341\|silA\|sp\|Q9ZHC9\|SILA_SALTM |

| | | | | | | | | | | | | | | | | | | |
|---|---|---|---|---|---|---|---|---|---|---|---|---|---|---|---|---|---|---|
| 635_plasmid_AA831 | silB | *Phytobacter ursingii* | Pu-PT4d | 9 | EHEKLO_0031 | BAC0342\|silB\|sp\|Q9ZHD0\|SILB_SALTM | 95.503 | 378 | 17 | 0 | 1 | 378 | 1 | 378 | 0 | 747 | 100 | BAC0342\|silB\|sp\|Q9ZHD0\|SILB_SALTM |
| 635_plasmid_AA831 | silB | *Phytobacter ursingii* | Pu-PT4d | 9 | EHEKLO_0201 | BAC0342\|silB\|sp\|Q9ZHD0\|SILB_SALTM | 96.047 | 430 | 17 | 0 | 1 | 430 | 1 | 430 | 0 | 857 | 100 | BAC0342\|silB\|sp\|Q9ZHD0\|SILB_SALTM |
| 635_plasmid_AA831 | silC | *Phytobacter ursingii* | Pu-PT4d | 9 | EHEKLO_0034 | BAC0343\|silC\|sp\|Q9ZHD2\|SILC_SALTM | 91.919 | 99 | 7 | 1 | 1 | 99 | 364 | 461 | 1,08E-42 | 182 | 100 | BAC0343\|silC\|sp\|Q9ZHD2\|SILC_SALTM |
| 635_plasmid_AA831 | silC | *Phytobacter ursingii* | Pu-PT4d | 9 | EHEKLO_0035 | BAC0343\|silC\|sp\|Q9ZHD2\|SILC_SALTM | 94.479 | 326 | 18 | 0 | 1 | 326 | 1 | 326 | 0 | 627 | 93 | BAC0343\|silC\|sp\|Q9ZHD2\|SILC_SALTM |
| 635_plasmid_AA831 | silC | *Phytobacter ursingii* | Pu-PT4d | 9 | EHEKLO_0203 | BAC0343\|silC\|sp\|Q9ZHD2\|SILC_SALTM | 96.746 | 461 | 15 | 0 | 1 | 461 | 1 | 461 | 0 | 908 | 100 | BAC0343\|silC\|sp\|Q9ZHD2\|SILC_SALTM |
| 635_plasmid_AA831 | silE | *Phytobacter ursingii* | Pu-PT4d | 9 | EHEKLO_0039 | BAC0344\|silE\|sp\|Q9Z4N3\|SILE_SALTM | 86.014 | 143 | 20 | 0 | 1 | 143 | 1 | 143 | 3,92E-72 | 248 | 100 | BAC0344\|silE\|sp\|Q9Z4N3\|SILE_SALTM |
| 635_plasmid_AA831 | silE | *Phytobacter ursingii* | Pu-PT4d | 9 | EHEKLO_0206 | BAC0344\|silE\|sp\|Q9Z4N3\|SILE_SALTM | 86.014 | 143 | 20 | 0 | 1 | 143 | 1 | 143 | 3,92E-72 | 248 | 100 | BAC0344\|silE\|sp\|Q9Z4N3\|SILE_SALTM |
| 635_plasmid_AA831 | silF | *Phytobacter ursingii* | Pu-PT4d | 9 | EHEKLO_0032 | tr\|R4WBT7\|R4WBT7_KLEPN | 96.809 | 94 | 3 | 0 | 3 | 96 | 24 | 117 | 3.17e-65 | 187 | 98 | tr\|R4WBT7\|R4WBT7_KLEPN |
| 635_plasmid_AA831 | silF | *Phytobacter ursingii* | Pu-PT4d | 9 | EHEKLO_0033 | tr\|R4WBT7\|R4WBT7_KLEPN | 92 | 25 | 2 | 0 | 1 | 25 | 1 | 25 | 1.11e-11 | 49.3 | 86 | tr\|R4WBT7\|R4WBT7_KLEPN |
| 635_plasmid_AA831 | silF | *Phytobacter ursingii* | Pu-PT4d | 9 | EHEKLO_0202 | tr\|R4WBT7\|R4WBT7_KLEPN | 97.436 | 117 | 3 | 0 | 1 | 117 | 1 | 117 | 1.37e-82 | 232 | 100 | tr\|R4WBT7\|R4WBT7_KLEPN |
| 635_plasmid_AA831 | silP | *Phytobacter ursingii* | Pu-PT4d | 9 | EHEKLO_0027 | BAC0346\|silP\|sp\|Q9ZHC7\|SILP_SALTM | 97.5 | 120 | 3 | 0 | 1 | 120 | 538 | 657 | 6.32e-76 | 236 | 91 | BAC0346\|silP\|sp\|Q9ZHC7\|SILP_SALTM |
| 635_plasmid_AA831 | silP | *Phytobacter ursingii* | Pu-PT4d | 9 | EHEKLO_0028 | BAC0346\|silP\|sp\|Q9ZHC7\|SILP_SALTM | 96.286 | 377 | 13 | 1 | 1 | 376 | 11 | 387 | 0 | 766 | 90 | BAC0346\|silP\|sp\|Q9ZHC7\|SILP_SALTM |
| 635_plasmid_AA831 | silP | *Phytobacter ursingii* | Pu-PT4d | 9 | EHEKLO_0198 | BAC0346\|silP\|sp\|Q9ZHC7\|SILP_SALTM | 98.403 | 814 | 12 | 1 | 1 | 813 | 11 | 824 | 0 | 1629 | 100 | BAC0346\|silP\|sp\|Q9ZHC7\|SILP_SALTM |
| 635_plasmid_AA831 | silR | *Phytobacter ursingii* | Pu-PT4d | 9 | EHEKLO_0036 | BAC0347\|silR\|sp\|Q9ZHD3\|SILR_SALTM | 92.821 | 195 | 12 | 2 | 1 | 193 | 1 | 195 | 2.81e-128 | 356 | 97 | BAC0347\|silR\|sp\|Q9ZHD3\|SILR_SALTM |
| 635_plasmid_AA831 | silR | *Phytobacter ursingii* | Pu-PT4d | 9 | EHEKLO_0204 | BAC0347\|silR\|sp\|Q9ZHD3\|SILR_SALTM | 92.982 | 228 | 14 | 2 | 1 | 226 | 1 | 228 | 1,07E-136 | 419 | 100 | BAC0347\|silR\|sp\|Q9ZHD3\|SILR_SALTM |
| 635_plasmid_AA831 | silS | *Phytobacter ursingii* | Pu-PT4d | 9 | EHEKLO_0037 | BAC0348\|silS\|sp\|Q9ZHD4\|SILS_SALTM | 90.385 | 104 | 10 | 0 | 1 | 104 | 35 | 138 | 2.27e-62 | 192 | 98 | BAC0348\|silS\|sp\|Q9ZHD4\|SILS_SALTM |
| 635_plasmid_AA831 | silS | *Phytobacter ursingii* | Pu-PT4d | 9 | EHEKLO_0038 | BAC0348\|silS\|sp\|Q9ZHD4\|SILS_SALTM | 89.562 | 297 | 27 | 3 | 1 | 293 | 198 | 494 | 0 | 531 | 99 | BAC0348\|silS\|sp\|Q9ZHD4\|SILS_SALTM |
| 635_plasmid_AA831 | silS | *Phytobacter ursingii* | Pu-PT4d | 9 | EHEKLO_0205 | BAC0348\|silS\|sp\|Q9ZHD4\|SILS_SALTM | 91.498 | 494 | 38 | 3 | 1 | 490 | 1 | 494 | 0 | 907 | 99 | BAC0348\|silS\|sp\|Q9ZHD4\|SILS_SALTM |
| 7270_chromosome | acrA | *Phytobacter diazotrophicus* | Pd-PT1 | | DCPPGJ_04844 | BAC0005\|acrA\|sp\|P0AE06\|ACRA_ECOLI | 84.171 | 398 | 62 | 1 | 1 | 398 | 1 | 397 | 0 | 642 | 100 | BAC0005\|acrA\|sp\|P0AE06\|ACRA_ECOLI |
| 7270_chromosome | acrB | *Phytobacter diazotrophicus* | Pd-PT1 | | DCPPGJ_04843 | BAC0006\|acrB\|sp\|P31224\|ACRB_ECOLI | 89.228 | 1049 | 113 | 0 | 1 | 1049 | 1 | 1049 | 0 | 1907 | 100 | BAC0006\|acrB\|sp\|P31224\|ACRB_ECOLI |
| 7270_chromosome | acrD | *Phytobacter diazotrophicus* | Pd-PT1 | | DCPPGJ_02140 | BAC0563\|acrD\|tr\|Q8ZN77\|Q8ZN77_SALTY | 90.725 | 1035 | 96 | 0 | 1 | 1035 | 1 | 1035 | 0 | 1945 | 99 | BAC0563\|acrD\|tr\|Q8ZN77\|Q8ZN77_SALTY |
| 7270_chromosome | actP/yjcG | *Phytobacter diazotrophicus* | Pd-PT1 | | DCPPGJ_03996 | BAC0564\|actP/yjcG\|sp\|P32705\|ACTP_ECOL | 90.71 | 549 | 51 | 0 | 1 | 549 | 1 | 549 | 0 | 1009 | 100 | BAC0564\|actP/yjcG\|sp\|P32705\|ACTP_ECOLI |
| 7270_chromosome | arsB | *Phytobacter diazotrophicus* | Pd-PT1 | | DCPPGJ_00549 | BAC0577\|arsB\|sp\|P74985\|ARSB_YEREN | 90.443 | 429 | 41 | 0 | 1 | 429 | 1 | 429 | 0 | 769 | 100 | BAC0577\|arsB\|sp\|P74985\|ARSB_YEREN |
| 7270_chromosome | arsC | *Phytobacter diazotrophicus* | Pd-PT1 | | DCPPGJ_00548 | BAC0584\|arsC\|sp\|O50595\|ARSC_ACIMA | 83.688 | 141 | 23 | 0 | 1 | 141 | 1 | 141 | 3,01E-75 | 256 | 100 | BAC0584\|arsC\|sp\|O50595\|ARSC_ACIMA |
| 7270_chromosome | arsC | *Phytobacter diazotrophicus* | Pd-PT1 | | DCPPGJ_01078 | BAC0584\|arsC\|sp\|O50595\|ARSC_ACIMA | 92.199 | 141 | 11 | 0 | 1 | 141 | 1 | 141 | 3,26E-80 | 269 | 100 | BAC0584\|arsC\|sp\|O50595\|ARSC_ACIMA |
| 7270_chromosome | arsH | *Phytobacter diazotrophicus* | Pd-PT1 | | DCPPGJ_00551 | BAC0034\|arsH\|tr\|E8PS81\|E8PS81_YERPE | 92.241 | 232 | 18 | 0 | 1 | 232 | 1 | 232 | 7,10E-150 | 450 | 100 | BAC0034\|arsH\|tr\|E8PS81\|E8PS81_YERPE |
| 7270_chromosome | arsR | *Phytobacter diazotrophicus* | Pd-PT1 | | DCPPGJ_00550 | BAC0588\|arsR\|tr\|P74986\|P74986_YEREN | 82.178 | 101 | 17 | 1 | 1 | 100 | 1 | 101 | 9.43e-59 | 172 | 94 | BAC0588\|arsR\|tr\|P74986\|P74986_YEREN |
| 7270_chromosome | baeR | *Phytobacter diazotrophicus* | Pd-PT1 | | DCPPGJ_01801 | BAC0039\|baeR\|sp\|P69228\|BAER_ECOLI | 93.75 | 240 | 15 | 0 | 1 | 240 | 1 | 240 | 7,63E-154 | 461 | 100 | BAC0039\|baeR\|sp\|P69228\|BAER_ECOLI |
| 7270_chromosome | bcr | *Phytobacter diazotrophicus* | Pd-PT1 | | DCPPGJ_01909 | BAC0041\|bcr\|sp\|P28246\|BCR_ECOLI | 85.859 | 396 | 56 | 0 | 1 | 396 | 1 | 396 | 0 | 662 | 99 | BAC0041\|bcr\|sp\|P28246\|BCR_ECOLI |
| 7270_chromosome | bhsA/ycfR/com | *Phytobacter diazotrophicus* | Pd-PT1 | | DCPPGJ_01425 | BAC0049\|bhsA/ycfR/comC\|sp\|P0AB40\|BHSA | 81.176 | 85 | 16 | 0 | 1 | 85 | 1 | 85 | 2,21E-31 | 141 | 100 | BAC0049\|bhsA/ycfR/comC\|sp\|P0AB40\|BHSA_ |
| 7270_chromosome | copA | *Phytobacter diazotrophicus* | Pd-PT1 | | DCPPGJ_04866 | BAC0725\|copA\|sp\|Q59385\|COPA_ECOLI | 85.252 | 834 | 122 | 1 | 1 | 833 | 1 | 834 | 0 | 1394 | 100 | BAC0725\|copA\|sp\|Q59385\|COPA_ECOLI |
| 7270_chromosome | corA | *Phytobacter diazotrophicus* | Pd-PT1 | | DCPPGJ_03823 | BAC0641\|corA\|sp\|P0A2R8\|CORA_SALTY | 95.253 | 316 | 15 | 0 | 1 | 316 | 1 | 316 | 0 | 616 | 100 | BAC0641\|corA\|sp\|P0A2R8\|CORA_SALTY |
| 7270_chromosome | corC | *Phytobacter diazotrophicus* | Pd-PT1 | | DCPPGJ_05297 | BAC0088\|corC\|sp\|P0A2L3\|CORC_SALTY | 93.836 | 292 | 17 | 1 | 1 | 291 | 1 | 292 | 0 | 529 | 100 | BAC0088\|corC\|sp\|P0A2L3\|CORC_SALTY |
| 7270_chromosome | corD | *Phytobacter diazotrophicus* | Pd-PT1 | | DCPPGJ_04421 | BAC0644\|corD\|sp\|Q56017\|APAG_SALTY | 84.8 | 125 | 19 | 0 | 1 | 125 | 1 | 125 | 2.34e-77 | 220 | 100 | BAC0644\|corD\|sp\|Q56017\|APAG_SALTY |
| 7270_chromosome | cpxA | *Phytobacter diazotrophicus* | Pd-PT1 | | DCPPGJ_03702 | BAC0532\|cpxA\|tr\|C4WZK5\|C4WZK5_KLEPN | 94.53 | 457 | 25 | 0 | 1 | 457 | 1 | 457 | 0 | 822 | 100 | BAC0532\|cpxA\|tr\|C4WZK5\|C4WZK5_KLEPN |
| 7270_chromosome | cpxR | *Phytobacter diazotrophicus* | Pd-PT1 | | DCPPGJ_03703 | BAC0533\|cpxR\|tr\|C4WZK6\|C4WZK6_KLEPN | 96.121 | 232 | 9 | 0 | 1 | 232 | 1 | 232 | 4.62e-155 | 425 | 100 | BAC0533\|cpxR\|tr\|C4WZK6\|C4WZK6_KLEPN |
| 7270_chromosome | cueR/ybbI | *Phytobacter diazotrophicus* | Pd-PT1 | | DCPPGJ_04908 | BAC0105\|cueR/ybbI\|sp\|P0A9G4\|CUER_ECO | 84.328 | 134 | 21 | 0 | 1 | 134 | 1 | 134 | 2.71e-86 | 243 | 97 | BAC0105\|cueR/ybbI\|sp\|P0A9G4\|CUER_ECOL |
| 7270_chromosome | cutA | *Phytobacter diazotrophicus* | Pd-PT1 | | DCPPGJ_04084 | BAC0113\|cutA\|sp\|P69488\|CUTA_ECOLI | 80.392 | 102 | 20 | 0 | 6 | 107 | 11 | 112 | 8.94e-61 | 177 | 95 | BAC0113\|cutA\|sp\|P69488\|CUTA_ECOLI |
| 7270_chromosome | cutE/lnt | *Phytobacter diazotrophicus* | Pd-PT1 | | DCPPGJ_05296 | BAC0115\|cutE/lnt\|sp\|P23930\|LNT_ECOLI | 83.398 | 512 | 85 | 0 | 1 | 512 | 1 | 512 | 0 | 882 | 100 | BAC0115\|cutE/lnt\|sp\|P23930\|LNT_ECOLI |
| 7270_chromosome | dsbA | *Phytobacter diazotrophicus* | Pd-PT1 | | DCPPGJ_03642 | BAC0136\|dsbA\|sp\|P0AEG4\|DSBA_ECOLI | 80.769 | 208 | 39 | 1 | 1 | 207 | 1 | 208 | 3,51E-114 | 360 | 100 | BAC0136\|dsbA\|sp\|P0AEG4\|DSBA_ECOLI |
| 7270_chromosome | dsbB | *Phytobacter diazotrophicus* | Pd-PT1 | | DCPPGJ_00266 | BAC0137\|dsbB\|sp\|P0A6M2\|DSBB_ECOLI | 82.955 | 176 | 30 | 0 | 1 | 176 | 1 | 176 | 1.18e-112 | 313 | 100 | BAC0137\|dsbB\|sp\|P0A6M2\|DSBB_ECOLI |
| 7270_chromosome | dsbC | *Phytobacter diazotrophicus* | Pd-PT1 | | DCPPGJ_02642 | BAC0138\|dsbC\|sp\|P0AEG6\|DSBC_ECOLI | 82.278 | 237 | 41 | 1 | 1 | 237 | 1 | 236 | 5,42E-135 | 412 | 100 | BAC0138\|dsbC\|sp\|P0AEG6\|DSBC_ECOLI |
| 7270_chromosome | emmdR | *Phytobacter diazotrophicus* | Pd-PT1 | | DCPPGJ_01674 | BAC0146\|emmdR\|tr\|D5CJ69\|D5CJ69_ENTC | 89.542 | 459 | 48 | 0 | 1 | 459 | 1 | 459 | 0 | 825 | 99 | BAC0146\|emmdR\|tr\|D5CJ69\|D5CJ69_ENTCC |
| 7270_chromosome | emrA | *Phytobacter diazotrophicus* | Pd-PT1 | | DCPPGJ_02374 | BAC0147\|emrA\|sp\|P27303\|EMRA_ECOLI | 83.077 | 390 | 66 | 0 | 1 | 390 | 1 | 390 | 0 | 659 | 100 | BAC0147\|emrA\|sp\|P27303\|EMRA_ECOLI |
| 7270_chromosome | emrB | *Phytobacter diazotrophicus* | Pd-PT1 | | DCPPGJ_02375 | BAC0148\|emrB\|sp\|P0AEJ0\|EMRB_ECOLI | 94.024 | 502 | 30 | 0 | 1 | 502 | 1 | 502 | 0 | 939 | 98 | BAC0148\|emrB\|sp\|P0AEJ0\|EMRB_ECOLI |
| 7270_chromosome | emrD | *Phytobacter diazotrophicus* | Pd-PT1 | | DCPPGJ_03561 | BAC0149\|emrD\|sp\|P31442\|EMRD_ECOLI | 82.308 | 390 | 69 | 0 | 1 | 390 | 1 | 390 | 0 | 566 | 94 | BAC0149\|emrD\|sp\|P31442\|EMRD_ECOLI |
| 7270_chromosome | emrR | *Phytobacter diazotrophicus* | Pd-PT1 | | DCPPGJ_02373 | BAC0559\|emrR\|sp\|P0ACR9\|MPRA_ECOLI | 91.429 | 175 | 15 | 0 | 1 | 175 | 1 | 175 | 1,52E-105 | 335 | 99 | BAC0559\|emrR\|sp\|P0ACR9\|MPRA_ECOLI |
| 7270_chromosome | fabI | *Phytobacter diazotrophicus* | Pd-PT1 | | DCPPGJ_00977 | BAC0156\|fabI\|sp\|P0AEK4\|FABI_ECOLI | 93.893 | 262 | 16 | 0 | 1 | 262 | 1 | 262 | 0 | 510 | 100 | BAC0156\|fabI\|sp\|P0AEK4\|FABI_ECOLI |
| 7270_chromosome | fieF/yiip | *Phytobacter diazotrophicus* | Pd-PT1 | | DCPPGJ_03705 | BAC0167\|fieF/yiip\|sp\|P69380\|FIEF_ECOLI | 88.356 | 292 | 34 | 0 | 1 | 292 | 1 | 292 | 0 | 516 | 99 | BAC0167\|fieF/yiip\|sp\|P69380\|FIEF_ECOLI |
| 7270_chromosome | glpF | *Phytobacter diazotrophicus* | Pd-PT1 | | DCPPGJ_03718 | BAC0181\|glpF\|sp\|P0AER0\|GLPF_ECOLI | 89.362 | 282 | 29 | 1 | 1 | 282 | 1 | 281 | 0 | 515 | 100 | BAC0181\|glpF\|sp\|P0AER0\|GLPF_ECOLI |
| 7270_chromosome | ibpA | *Phytobacter diazotrophicus* | Pd-PT1 | | DCPPGJ_03571 | BAC0194\|ibpA\|sp\|P0C054\|IBPA_ECOLI | 94.161 | 137 | 8 | 0 | 1 | 137 | 1 | 137 | 9,34E-80 | 265 | 100 | BAC0194\|ibpA\|sp\|P0C054\|IBPA_ECOLI |
| 7270_chromosome | ibpB | *Phytobacter diazotrophicus* | Pd-PT1 | | DCPPGJ_03570 | BAC0195\|ibpB\|sp\|P0C058\|IBPB_ECOLI | 80.986 | 142 | 27 | 0 | 1 | 142 | 1 | 142 | 2,54E-70 | 244 | 100 | BAC0195\|ibpB\|sp\|P0C058\|IBPB_ECOLI |
| 7270_chromosome | iclR | *Phytobacter diazotrophicus* | Pd-PT1 | | DCPPGJ_03924 | BAC0196\|iclR\|sp\|P16528\|ICLR_ECOLI | 87.591 | 274 | 34 | 0 | 1 | 274 | 1 | 274 | 0 | 497 | 99 | BAC0196\|iclR\|sp\|P16528\|ICLR_ECOLI |
| 7270_chromosome | kexD | *Phytobacter diazotrophicus* | Pd-PT1 | | DCPPGJ_01157 | BAC0492\|kexD\|tr\|A6TA71\|A6TA71_KLEP7 | 85.921 | 1037 | 146 | 0 | 1 | 1037 | 1 | 1037 | 0 | 1835 | 99 | BAC0492\|kexD\|tr\|A6TA71\|A6TA71_KLEP7 |
| 7270_chromosome | kpnE | *Phytobacter diazotrophicus* | Pd-PT1 | | DCPPGJ_01058 | BAC0476\|kpnE\|tr\|C4X7Z3\|C4X7Z3_KLEPN | 81.667 | 120 | 22 | 0 | 1 | 120 | 1 | 120 | 1.63e-65 | 189 | 100 | BAC0476\|kpnE\|tr\|C4X7Z3\|C4X7Z3_KLEPN |
| 7270_chromosome | kpnF | *Phytobacter diazotrophicus* | Pd-PT1 | | DCPPGJ_01057 | BAC0477\|kpnF\|tr\|C4X7Z4\|C4X7Z4_KLEPN | 83.486 | 109 | 18 | 0 | 1 | 109 | 1 | 109 | 6.4e-63 | 182 | 100 | BAC0477\|kpnF\|tr\|C4X7Z4\|C4X7Z4_KLEPN |
| 7270_chromosome | kpnO | *Phytobacter diazotrophicus* | Pd-PT1 | | DCPPGJ_01928 | BAC0529\|kpnO\|tr\|C4XBC3\|C4XBC3_KLEPN | 82.4 | 375 | 54 | 3 | 1 | 373 | 1 | 365 | 0 | 606 | 100 | BAC0529\|kpnO\|tr\|C4XBC3\|C4XBC3_KLEPN |
| 7270_chromosome | marA | *Phytobacter diazotrophicus* | Pd-PT1 | | DCPPGJ_00662 | BAC0560\|marA\|sp\|P0ACH5\|MARA_ECOLI | 92.126 | 127 | 10 | 0 | 1 | 127 | 1 | 127 | 2,63E-71 | 245 | 100 | BAC0560\|marA\|sp\|P0ACH5\|MARA_ECOLI |
| 7270_chromosome | marR | *Phytobacter diazotrophicus* | Pd-PT1 | | DCPPGJ_00663 | BAC0561\|marR\|sp\|P27245\|MARR_ECOLI | 86.806 | 144 | 19 | 0 | 11 | 154 | 1 | 144 | 8.17e-94 | 263 | 94 | BAC0561\|marR\|sp\|P27245\|MARR_ECOLI |
| 7270_chromosome | mdfA/cmr | *Phytobacter diazotrophicus* | Pd-PT1 | | DCPPGJ_05496 | BAC0208\|mdfA/cmr\|sp\|P0AEY8\|MDFA_ECO | 87.286 | 409 | 52 | 0 | 1 | 409 | 1 | 409 | 0 | 716 | 99 | BAC0208\|mdfA/cmr\|sp\|P0AEY8\|MDFA_ECOL |
| 7270_chromosome | mdtB/yegN | *Phytobacter diazotrophicus* | Pd-PT1 | | DCPPGJ_01797 | BAC0211\|mdtB/yegN\|sp\|P76398\|MDTB_ECO | 90.192 | 1040 | 102 | 0 | 1 | 1040 | 1 | 1040 | 0 | 1837 | 100 | BAC0211\|mdtB/yegN\|sp\|P76398\|MDTB_ECOL |
| 7270_chromosome | mdtC/yegO | *Phytobacter diazotrophicus* | Pd-PT1 | | DCPPGJ_01798 | BAC0212\|mdtC/yegO\|sp\|P76399\|MDTC_ECO | 89.561 | 1025 | 107 | 0 | 1 | 1025 | 1 | 1025 | 0 | 1819 | 100 | BAC0212\|mdtC/yegO\|sp\|P76399\|MDTC_ECO |
| 7270_chromosome | mdtG/yceE | *Phytobacter diazotrophicus* | Pd-PT1 | | DCPPGJ_01488 | BAC0215\|mdtG/yceE\|sp\|P25744\|MDTG_ECO | 83.168 | 404 | 68 | 0 | 2 | 405 | 5 | 408 | 0 | 660 | 99 | BAC0215\|mdtG/yceE\|sp\|P25744\|MDTG_ECO |
| 7270_chromosome | mdtK/ydhE | *Phytobacter diazotrophicus* | Pd-PT1 | | DCPPGJ_01260 | BAC0218\|mdtK/ydhE\|sp\|P37340\|MDTK_ECO | 89.278 | 457 | 49 | 0 | 1 | 457 | 1 | 457 | 0 | 814 | 100 | BAC0218\|mdtK/ydhE\|sp\|P37340\|MDTK_ECOL |
| 7270_chromosome | mgtA | *Phytobacter diazotrophicus* | Pd-PT1 | | DCPPGJ_04212 | BAC0087\|mgtA\|sp\|P0ABB8\|ATMA_ECOLI | 85.128 | 901 | 131 | 1 | 1 | 901 | 1 | 898 | 0 | 1600 | 100 | BAC0087\|mgtA\|sp\|P0ABB8\|ATMA_ECOLI |
| 7270_chromosome | mntH/yfeP | *Phytobacter diazotrophicus* | Pd-PT1 | | DCPPGJ_02099 | BAC0251\|mntH/yfeP\|sp\|P0A769\|MNTH_ECO | 90.291 | 412 | 40 | 0 | 1 | 412 | 1 | 412 | 0 | 731 | 100 | BAC0251\|mntH/yfeP\|sp\|P0A769\|MNTH_ECOL |
| 7270_chromosome | mntP/yebN | *Phytobacter diazotrophicus* | Pd-PT1 | | DCPPGJ_00239 | BAC0252\|mntP/yebN\|sp\|P76264\|MNTP_ECO | 82.796 | 186 | 32 | 0 | 1 | 186 | 1 | 186 | 2.72e-113 | 316 | 99 | BAC0252\|mntP/yebN\|sp\|P76264\|MNTP_ECO |
| 7270_chromosome | mntR | *Phytobacter diazotrophicus* | Pd-PT1 | | DCPPGJ_05438 | BAC0253\|mntR\|sp\|P0A9F1\|MNTR_ECOLI | 89.542 | 153 | 15 | 1 | 1 | 152 | 1 | 153 | 6,73E-81 | 269 | 97 | BAC0253\|mntR\|sp\|P0A9F1\|MNTR_ECOLI |
| 7270_chromosome | modA | *Phytobacter diazotrophicus* | Pd-PT1 | | DCPPGJ_05380 | BAC0609\|modA\|sp\|P37329\|MODA_ECOLI | 83.529 | 255 | 42 | 0 | 1 | 255 | 1 | 255 | 6.3e-160 | 439 | 99 | BAC0609\|modA\|sp\|P37329\|MODA_ECOLI |
| 7270_chromosome | modB | *Phytobacter diazotrophicus* | Pd-PT1 | | DCPPGJ_05381 | BAC0610\|modB\|sp\|P0AF01\|MODB_ECOLI | 91.703 | 229 | 19 | 0 | 1 | 229 | 1 | 229 | 1.23e-140 | 388 | 100 | BAC0610\|modB\|sp\|P0AF01\|MODB_ECOLI |
| 7270_chromosome | modC | *Phytobacter diazotrophicus* | Pd-PT1 | | DCPPGJ_05382 | BAC0611\|modC\|sp\|P09833\|MODC_ECOLI | 85.795 | 352 | 50 | 0 | 1 | 352 | 1 | 352 | 0 | 583 | 100 | BAC0611\|modC\|sp\|P09833\|MODC_ECOLI |
| 7270_chromosome | modE | *Phytobacter diazotrophicus* | Pd-PT1 | | DCPPGJ_05377 | BAC0608\|modE\|sp\|P0A9G8\|MODE_ECOLI | 82.061 | 262 | 47 | 0 | 1 | 262 | 1 | 262 | 1.69e-141 | 393 | 100 | BAC0608\|modE\|sp\|P0A9G8\|MODE_ECOLI |
| 7270_chromosome | nfsA | *Phytobacter diazotrophicus* | Pd-PT1 | | DCPPGJ_05512 | BAC0540\|nfsA\|sp\|P17117\|NFSA_ECOLI | 81.667 | 240 | 44 | 0 | 1 | 240 | 1 | 240 | 3,13E-128 | 398 | 100 | BAC0540\|nfsA\|sp\|P17117\|NFSA_ECOLI |
| 7270_chromosome | nikA | *Phytobacter diazotrophicus* | Pd-PT1 | | DCPPGJ_03273 | BAC0270\|nikA\|sp\|P33590\|NIKA_ECOLI | 80.88 | 523 | 100 | 0 | 1 | 523 | 2 | 524 | 0 | 899 | 100 | BAC0270\|nikA\|sp\|P33590\|NIKA_ECOLI |
| 7270_chromosome | nikB | *Phytobacter diazotrophicus* | Pd-PT1 | | DCPPGJ_03274 | BAC0271\|nikB\|sp\|P33591\|NIKB_ECOLI | 84.076 | 314 | 50 | 0 | 1 | 314 | 1 | 314 | 0 | 548 | 100 | BAC0271\|nikB\|sp\|P33591\|NIKB_ECOLI |
| 7270_chromosome | nikC | *Phytobacter diazotrophicus* | Pd-PT1 | | DCPPGJ_03275 | BAC0272\|nikC\|sp\|P0AFA9\|NIKC_ECOLI | 84.477 | 277 | 43 | 0 | 1 | 277 | 1 | 277 | 5.59e-163 | 449 | 100 | BAC0272\|nikC\|sp\|P0AFA9\|NIKC_ECOLI |
| 7270_chromosome | nikR | *Phytobacter diazotrophicus* | Pd-PT1 | | DCPPGJ_03278 | BAC0275\|nikR\|sp\|P0A6Z6\|NIKR_ECOLI | 81.818 | 132 | 24 | 0 | 1 | 132 | 1 | 132 | 2.55e-68 | 198 | 89 | BAC0275\|nikR\|sp\|P0A6Z6\|NIKR_ECOLI |
| 7270_chromosome | oqxA | *Phytobacter diazotrophicus* | Pd-PT1 | | DCPPGJ_00375 | BAC0294\|oqxA\|tr\|Q69HW3\|Q69HW3_ECOL | 90.537 | 391 | 37 | 0 | 1 | 391 | 1 | 391 | 0 | 684 | 100 | BAC0294\|oqxA\|tr\|Q69HW3\|Q69HW3_ECOLX |
| 7270_chromosome | oqxB | *Phytobacter diazotrophicus* | Pd-PT1 | | DCPPGJ_00374 | BAC0295\|oqxB\|tr\|Q69HW2\|Q69HW2_ECOL | 96.952 | 1050 | 32 | 0 | 1 | 1050 | 1 | 1050 | 0 | 2056 | 100 | BAC0295\|oqxB\|tr\|Q69HW2\|Q69HW2_ECOLX |
| 7270_chromosome | ostA/lptD | *Phytobacter diazotrophicus* | Pd-PT1 | | DCPPGJ_04425 | BAC0296\|ostA/lptD\|sp\|P31554\|LPTD_ECOLI | 82.398 | 784 | 134 | 3 | 9 | 788 | 1 | 784 | 0 | 1366 | 99 | BAC0296\|ostA/lptD\|sp\|P31554\|LPTD_ECOLI |
| 7270_chromosome | oxyRkp | *Phytobacter diazotrophicus* | Pd-PT1 | | DCPPGJ_03755 | BAC0536\|oxyRkp\|tr\|C4WZN6\|C4WZN6_KLE | 97.705 | 305 | 7 | 0 | 1 | 305 | 1 | 305 | 0 | 611 | 100 | BAC0536\|oxyRkp\|tr\|C4WZN6\|C4WZN6_KLEP |
| 7270_chromosome | pcoA | *Phytobacter diazotrophicus* | Pd-PT1 | | DCPPGJ_01553 | BAC0303\|pcoA\|sp\|Q47452\|PCOA_ECOLX | 100 | 605 | 0 | 0 | 1 | 605 | 1 | 605 | 0 | 1255 | 100 | BAC0303\|pcoA\|sp\|Q47452\|PCOA_ECOLX |
| 7270_chromosome | pcoB | *Phytobacter diazotrophicus* | Pd-PT1 | | DCPPGJ_01552 | BAC0304\|pcoB\|sp\|Q47453\|PCOB_ECOLX | 100 | 296 | 0 | 0 | 3 | 298 | 1 | 296 | 0 | 609 | 99 | BAC0304\|pcoB\|sp\|Q47453\|PCOB_ECOLX |
| 7270_chromosome | pcoC | *Phytobacter diazotrophicus* | Pd-PT1 | | DCPPGJ_01551 | BAC0305\|pcoC\|sp\|Q47454\|PCOC_ECOLX | 100 | 126 | 0 | 0 | 1 | 126 | 1 | 126 | 1,04E-75 | 256 | 100 | BAC0305\|pcoC\|sp\|Q47454\|PCOC_ECOLX |
| 7270_chromosome | pcoD | *Phytobacter diazotrophicus* | Pd-PT1 | | DCPPGJ_01550 | BAC0306\|pcoD\|sp\|Q47455\|PCOD_ECOLX | 99.676 | 309 | 1 | 0 | 1 | 309 | 1 | 309 | 0 | 611 | 100 | BAC0306\|pcoD\|sp\|Q47455\|PCOD_ECOLX |
| 7270_chromosome | pcoE | *Phytobacter diazotrophicus* | Pd-PT1 | | DCPPGJ_01547 | BAC0307\|pcoE\|sp\|Q47459\|PCOE_ECOLX | 90.972 | 144 | 13 | 0 | 1 | 144 | 1 | 144 | 1.94e-83 | 237 | 100 | BAC0307\|pcoE\|sp\|Q47459\|PCOE_ECOLX |
| 7270_chromosome | pcoR | *Phytobacter diazotrophicus* | Pd-PT1 | | DCPPGJ_01549 | BAC0308\|pcoR\|sp\|Q47456\|PCOR_ECOLX | 99.558 | 226 | 1 | 0 | 1 | 226 | 1 | 226 | 4.31e-167 | 455 | 100 | BAC0308\|pcoR\|sp\|Q47456\|PCOR_ECOLX |
| 7270_chromosome | pcoS | *Phytobacter diazotrophicus* | Pd-PT1 | | DCPPGJ_01548 | BAC0309\|pcoS\|sp\|Q47457\|PCOS_ECOLX | 98.712 | 466 | 6 | 0 | 1 | 466 | 1 | 466 | 0 | 945 | 100 | BAC0309\|pcoS\|sp\|Q47457\|PCOS_ECOLX |
| 7270_chromosome | phoB | *Phytobacter diazotrophicus* | Pd-PT1 | | DCPPGJ_01407 | BAC0530\|phoB\|tr\|C4X6T6\|C4X6T6_KLEPN | 90.991 | 222 | 20 | 0 | 1 | 222 | 15 | 236 | 3,26E-136 | 417 | 99 | BAC0530\|phoB\|tr\|C4X6T6\|C4X6T6_KLEPN |
| 7270_chromosome | phoR | *Phytobacter diazotrophicus* | Pd-PT1 | | DCPPGJ_01408 | BAC0531\|phoR\|tr\|C4X6T5\|C4X6T5_KLEPN | 81.59 | 478 | 87 | 1 | 1 | 477 | 5 | 482 | 0 | 827 | 99 | BAC0531\|phoR\|tr\|C4X6T5\|C4X6T5_KLEPN |
| 7270_chromosome | pitA | *Phytobacter diazotrophicus* | Pd-PT1 | | DCPPGJ_03325 | BAC0312\|pitA\|sp\|P0AFJ7\|PITA_ECOLI | 86.172 | 499 | 68 | 1 | 1 | 498 | 1 | 499 | 0 | 848 | 100 | BAC0312\|pitA\|sp\|P0AFJ7\|PITA_ECOLI |

| | | | | | | | | | | | | | | | | | | |
|---|---|---|---|---|---|---|---|---|---|---|---|---|---|---|---|---|---|---|
| 7270_chromosome | pstA | *Phytobacter diazotrophicus* | Pd-PT1 | | DCPPGJ_03601 | BAC0315\|pstA\|sp\|P07654\|PSTA_ECOLI | 91.525 | 295 | 25 | 0 | 1 | 295 | 1 | 295 | 0 | 544 | 100 | BAC0315\|pstA\|sp\|P07654\|PSTA_ECOLI |
| 7270_chromosome | pstB | *Phytobacter diazotrophicus* | Pd-PT1 | | DCPPGJ_03600 | BAC0316\|pstB\|sp\|P0AAH0\|PSTB_ECOLI | 97.276 | 257 | 7 | 0 | 1 | 257 | 1 | 257 | 0 | 526 | 100 | BAC0316\|pstB\|sp\|P0AAH0\|PSTB_ECOLI |
| 7270_chromosome | pstC | *Phytobacter diazotrophicus* | Pd-PT1 | | DCPPGJ_03602 | BAC0317\|pstC\|sp\|P0AGH8\|PSTC_ECOLI | 94.984 | 319 | 16 | 0 | 1 | 319 | 1 | 319 | 0 | 594 | 100 | BAC0317\|pstC\|sp\|P0AGH8\|PSTC_ECOLI |
| 7270_chromosome | pstS | *Phytobacter diazotrophicus* | Pd-PT1 | | DCPPGJ_03603 | BAC0318\|pstS\|sp\|P0AG82\|PSTS_ECOLI | 87.861 | 346 | 42 | 0 | 1 | 346 | 1 | 346 | 0 | 602 | 100 | BAC0318\|pstS\|sp\|P0AG82\|PSTS_ECOLI |
| 7270_chromosome | rcnR/yohL | *Phytobacter diazotrophicus* | Pd-PT1 | | DCPPGJ_02250 | BAC0332\|rcnR/yohL\|sp\|P64530\|RCNR_ECO | 87.778 | 90 | 11 | 0 | 1 | 90 | 1 | 90 | 2,23E-39 | 161 | 100 | BAC0332\|rcnR/yohL\|sp\|P64530\|RCNR_ECOL |
| 7270_chromosome | robA | *Phytobacter diazotrophicus* | Pd-PT1 | | DCPPGJ_04357 | BAC0334\|robA\|sp\|P0ACI0\|ROB_ECOLI | 81.315 | 289 | 54 | 0 | 1 | 289 | 1 | 289 | 2,26E-164 | 494 | 100 | BAC0334\|robA\|sp\|P0ACI0\|ROB_ECOLI |
| 7270_chromosome | rpoS | *Phytobacter diazotrophicus* | Pd-PT1 | | DCPPGJ_02468 | BAC0335\|rpoS\|sp\|P35540\|RPOS_SHIFL | 98.788 | 330 | 4 | 0 | 1 | 330 | 1 | 330 | 0 | 652 | 100 | BAC0335\|rpoS\|sp\|P35540\|RPOS_SHIFL |
| 7270_chromosome | silA | *Phytobacter diazotrophicus* | Pd-PT1 | | DCPPGJ_01560 | BAC0341\|silA\|sp\|Q9ZHC9\|SILA_SALTM | 99.332 | 1048 | 7 | 0 | 1 | 1048 | 1 | 1048 | 0 | 2106 | 100 | BAC0341\|silA\|sp\|Q9ZHC9\|SILA_SALTM |
| 7270_chromosome | silB | *Phytobacter diazotrophicus* | Pd-PT1 | | DCPPGJ_01561 | BAC0342\|silB\|sp\|Q9ZHD0\|SILB_SALTM | 96.279 | 430 | 16 | 0 | 1 | 430 | 1 | 430 | 0 | 858 | 100 | BAC0342\|silB\|sp\|Q9ZHD0\|SILB_SALTM |
| 7270_chromosome | silC | *Phytobacter diazotrophicus* | Pd-PT1 | | DCPPGJ_01563 | BAC0343\|silC\|sp\|Q9ZHD2\|SILC_SALTM | 96.746 | 461 | 15 | 0 | 1 | 461 | 1 | 461 | 0 | 908 | 100 | BAC0343\|silC\|sp\|Q9ZHD2\|SILC_SALTM |
| 7270_chromosome | silE | *Phytobacter diazotrophicus* | Pd-PT1 | | DCPPGJ_01566 | BAC0344\|silE\|sp\|Q9Z4N3\|SILE_SALTM | 80.42 | 143 | 28 | 0 | 1 | 143 | 1 | 143 | 1.19e-84 | 239 | 100 | BAC0344\|silE\|sp\|Q9Z4N3\|SILE_SALTM |
| 7270_chromosome | silF | *Phytobacter diazotrophicus* | Pd-PT1 | | DCPPGJ_01562 | tr\|R4WBT7\|R4WBT7_KLEPN | 97.436 | 117 | 3 | 0 | 1 | 117 | 1 | 117 | 1.37e-82 | 232 | 100 | tr\|R4WBT7\|R4WBT7_KLEPN |
| 7270_chromosome | silP | *Phytobacter diazotrophicus* | Pd-PT1 | | DCPPGJ_01558 | BAC0346\|silP\|sp\|Q9ZHC7\|SILP_SALTM | 98.157 | 814 | 14 | 1 | 1 | 813 | 11 | 824 | 0 | 1625 | 100 | BAC0346\|silP\|sp\|Q9ZHC7\|SILP_SALTM |
| 7270_chromosome | silR | *Phytobacter diazotrophicus* | Pd-PT1 | | DCPPGJ_01564 | BAC0347\|silR\|sp\|Q9ZHD3\|SILR_SALTM | 92.982 | 228 | 14 | 2 | 1 | 226 | 1 | 228 | 1,07E-136 | 419 | 100 | BAC0347\|silR\|sp\|Q9ZHD3\|SILR_SALTM |
| 7270_chromosome | silS | *Phytobacter diazotrophicus* | Pd-PT1 | | DCPPGJ_01565 | BAC0348\|silS\|sp\|Q9ZHD4\|SILS_SALTM | 92.713 | 494 | 32 | 3 | 1 | 490 | 1 | 494 | 0 | 922 | 99 | BAC0348\|silS\|sp\|Q9ZHD4\|SILS_SALTM |
| 7270_chromosome | smdA | *Phytobacter diazotrophicus* | Pd-PT1 | | DCPPGJ_04812 | BAC0353\|smdA\|tr\|A7VN01\|A7VN01_SERMA | 81.261 | 587 | 110 | 0 | 1 | 587 | 1 | 587 | 0 | 951 | 100 | BAC0353\|smdA\|tr\|A7VN01\|A7VN01_SERMA |
| 7270_chromosome | sodA | *Phytobacter diazotrophicus* | Pd-PT1 | | DCPPGJ_03698 | BAC0368\|sodA\|sp\|P00448\|SODM_ECOLI | 97.087 | 206 | 6 | 0 | 1 | 206 | 1 | 206 | 1,32E-136 | 417 | 100 | BAC0368\|sodA\|sp\|P00448\|SODM_ECOLI |
| 7270_chromosome | sodB | *Phytobacter diazotrophicus* | Pd-PT1 | | DCPPGJ_01249 | BAC0707\|sodB\|sp\|P0AGD3\|SODF_ECOLI | 90.674 | 193 | 18 | 0 | 1 | 193 | 1 | 193 | 2,05E-117 | 367 | 100 | BAC0707\|sodB\|sp\|P0AGD3\|SODF_ECOLI |
| 7270_chromosome | soxR | *Phytobacter diazotrophicus* | Pd-PT1 | | DCPPGJ_03986 | BAC0370\|soxR\|sp\|P0ACS2\|SOXR_ECOLI | 88.816 | 152 | 17 | 0 | 1 | 152 | 1 | 152 | 7,89E-86 | 281 | 100 | BAC0370\|soxR\|sp\|P0ACS2\|SOXR_ECOLI |
| 7270_chromosome | soxS | *Phytobacter diazotrophicus* | Pd-PT1 | | DCPPGJ_03985 | BAC0371\|soxS\|sp\|P0A9E2\|SOXS_ECOLI | 90.476 | 105 | 10 | 0 | 1 | 105 | 1 | 105 | 3.8e-69 | 197 | 98 | BAC0371\|soxS\|sp\|P0A9E2\|SOXS_ECOLI |
| 7270_chromosome | sugE | *Phytobacter diazotrophicus* | Pd-PT1 | | DCPPGJ_04099 | BAC0378\|sugE\|sp\|P69937\|SUGE_ECOLI | 87.5 | 104 | 13 | 0 | 1 | 104 | 1 | 104 | 3.32e-59 | 172 | 99 | BAC0378\|sugE\|sp\|P69937\|SUGE_ECOLI |
| 7270_chromosome | tolC | *Phytobacter diazotrophicus* | Pd-PT1 | | DCPPGJ_02813 | BAC0393\|tolC\|sp\|P02930\|TOLC_ECOLI | 86.57 | 484 | 61 | 2 | 1 | 480 | 1 | 484 | 0 | 825 | 99 | BAC0393\|tolC\|sp\|P02930\|TOLC_ECOLI |
| 7270_chromosome | ychH | *Phytobacter diazotrophicus* | Pd-PT1 | | DCPPGJ_00555 | BAC0434\|ychH\|sp\|P0AB49\|YCHH_ECOLI | 88.043 | 92 | 10 | 1 | 1 | 91 | 1 | 92 | 9,57E-32 | 140 | 100 | BAC0434\|ychH\|sp\|P0AB49\|YCHH_ECOLI |
| 7270_chromosome | yieF | *Phytobacter diazotrophicus* | Pd-PT1 | | DCPPGJ_03593 | BAC0541\|yieF\|sp\|P0AGE6\|YIEF_ECOLI | 86.631 | 187 | 25 | 0 | 1 | 187 | 1 | 187 | 2.32e-122 | 338 | 99 | BAC0541\|yieF\|sp\|P0AGE6\|YIEF_ECOLI |
| 7270_chromosome | zntR/yhdM | *Phytobacter diazotrophicus* | Pd-PT1 | | DCPPGJ_03102 | BAC0462\|zntR/yhdM\|sp\|P0ACS5\|ZNTR_ECO | 86.861 | 137 | 18 | 0 | 1 | 137 | 1 | 137 | 9.85e-90 | 252 | 99 | BAC0462\|zntR/yhdM\|sp\|P0ACS5\|ZNTR_ECO |
| 7270_chromosome | znuB/yebI | *Phytobacter diazotrophicus* | Pd-PT1 | | DCPPGJ_00194 | BAC0464\|znuB/yebI\|sp\|P39832\|ZNUB_ECOL | 93.103 | 261 | 18 | 0 | 1 | 261 | 1 | 261 | 2,35E-158 | 476 | 100 | BAC0464\|znuB/yebI\|sp\|P39832\|ZNUB_ECOLI |
| 7270_chromosome | znuC/yebM | *Phytobacter diazotrophicus* | Pd-PT1 | | DCPPGJ_00195 | BAC0465\|znuC/yebM\|sp\|P0A9X1\|ZNUC_EC | 88 | 250 | 30 | 0 | 1 | 250 | 1 | 250 | 2,53E-148 | 450 | 99 | BAC0465\|znuC/yebM\|sp\|P0A9X1\|ZNUC_ECO |
| 7270_chromosome | zraR/hydH | *Phytobacter diazotrophicus* | Pd-PT1 | | DCPPGJ_03907 | BAC0467\|zraR/hydH\|sp\|P14375\|ZRAR_ECO | 83.296 | 443 | 72 | 1 | 1 | 443 | 1 | 441 | 0 | 745 | 100 | BAC0467\|zraR/hydH\|sp\|P14375\|ZRAR_ECOL |
| 7270_chromosome | zupT/ygiE | *Phytobacter diazotrophicus* | Pd-PT1 | | DCPPGJ_02817 | BAC0469\|zupT/ygiE\|sp\|P0A8H3\|ZUPT_ECO | 88.803 | 259 | 27 | 1 | 1 | 259 | 1 | 257 | 9,00E-142 | 431 | 100 | BAC0469\|zupT/ygiE\|sp\|P0A8H3\|ZUPT_ECOL |
| 7270_chromosome | zur/yjbK | *Phytobacter diazotrophicus* | Pd-PT1 | | DCPPGJ_03965 | BAC0470\|zur/yjbK\|sp\|P0AC51\|ZUR_ECOLI | 88.304 | 171 | 20 | 0 | 1 | 171 | 1 | 171 | 2.17e-114 | 317 | 100 | BAC0470\|zur/yjbK\|sp\|P0AC51\|ZUR_ECOLI |
| 7270_plasmid_1 | merA | *Phytobacter diazotrophicus* | Pd-PT1 | 1 | CNMLEO_0033 | sp\|P94702\|MERA_ENTAG | 99.465 | 561 | 3 | 0 | 1 | 561 | 1 | 561 | 0 | 1131 | 100 | sp\|P94702\|MERA_ENTAG |
| 7270_plasmid_1 | merC | *Phytobacter diazotrophicus* | Pd-PT1 | 1 | CNMLEO_0032 | BAC0664\|merC\|tr\|O66048\|O66048_PSEST | 80.142 | 141 | 28 | 0 | 1 | 141 | 1 | 141 | 2,01E-63 | 226 | 100 | BAC0664\|merC\|tr\|O66048\|O66048_PSEST |
| 7270_plasmid_1 | merD | *Phytobacter diazotrophicus* | Pd-PT1 | 1 | CNMLEO_0034 | sp\|P0A2Q7\|MERD_ENTAG | 100 | 121 | 0 | 0 | 1 | 121 | 1 | 121 | 1.72e-83 | 235 | 100 | sp\|P0A2Q7\|MERD_ENTAG |
| 7270_plasmid_1 | merE | *Phytobacter diazotrophicus* | Pd-PT1 | 1 | CNMLEO_0035 | BAC0672\|merE\|tr\|Q79BE4\|Q79BE4_PSEST | 96.154 | 78 | 3 | 0 | 1 | 78 | 1 | 78 | 2,00E-51 | 150 | 100 | BAC0672\|merE\|tr\|Q79BE4\|Q79BE4_PSEST |
| 7270_plasmid_1 | merP | *Phytobacter diazotrophicus* | Pd-PT1 | 1 | CNMLEO_0031 | sp\|P0A218\|MERP_ENTCL | 100 | 91 | 0 | 0 | 1 | 91 | 1 | 91 | 9,90E-49 | 182 | 100 | sp\|P0A218\|MERP_ENTCL |
| 7270_plasmid_1 | merR | *Phytobacter diazotrophicus* | Pd-PT1 | 1 | CNMLEO_0029 | BAC0689\|merR\|tr\|Q934S8\|Q934S8_THIFE | 88.742 | 151 | 17 | 0 | 1 | 151 | 1 | 151 | 1.76e-98 | 275 | 100 | BAC0689\|merR\|tr\|Q934S8\|Q934S8_THIFE |
| 7270_plasmid_1 | merT | *Phytobacter diazotrophicus* | Pd-PT1 | 1 | CNMLEO_0030 | sp\|P94700\|MERT_ENTAG | 100 | 120 | 0 | 0 | 2 | 121 | 7 | 126 | 2.75e-84 | 237 | 99 | sp\|P94700\|MERT_ENTAG |
| 7270_plasmid_1 | qacEdelta1 | *Phytobacter diazotrophicus* | Pd-PT1 | 1 | CNMLEO_0060 | BAC0323\|qacEdelta1\|tr\|Q7BQY4\|Q7BQY4_P | 100 | 115 | 0 | 0 | 1 | 115 | 1 | 115 | 2,07E-61 | 219 | 100 | BAC0323\|qacEdelta1\|tr\|Q7BQY4\|Q7BQY4_PS |
| 835_plasmid_0 | merA | *Phytobacter diazotrophicus* | Pd-PT1 | 1 | KLLPLM_0084 | sp\|P94702\|MERA_ENTAG | 99.465 | 561 | 3 | 0 | 1 | 561 | 1 | 561 | 0 | 1131 | 100 | sp\|P94702\|MERA_ENTAG |
| 835_plasmid_0 | merC | *Phytobacter diazotrophicus* | Pd-PT1 | 1 | KLLPLM_0083 | BAC0664\|merC\|tr\|O66048\|O66048_PSEST | 80.142 | 141 | 28 | 0 | 1 | 141 | 1 | 141 | 2,01E-63 | 226 | 100 | BAC0664\|merC\|tr\|O66048\|O66048_PSEST |
| 835_plasmid_0 | merD | *Phytobacter diazotrophicus* | Pd-PT1 | 1 | KLLPLM_0085 | sp\|P0A2Q7\|MERD_ENTAG | 100 | 121 | 0 | 0 | 1 | 121 | 1 | 121 | 1.72e-83 | 235 | 100 | sp\|P0A2Q7\|MERD_ENTAG |
| 835_plasmid_0 | merE | *Phytobacter diazotrophicus* | Pd-PT1 | 1 | KLLPLM_0086 | BAC0672\|merE\|tr\|Q79BE4\|Q79BE4_PSEST | 96.154 | 78 | 3 | 0 | 1 | 78 | 1 | 78 | 2,00E-51 | 150 | 100 | BAC0672\|merE\|tr\|Q79BE4\|Q79BE4_PSEST |
| 835_plasmid_0 | merP | *Phytobacter diazotrophicus* | Pd-PT1 | 1 | KLLPLM_0082 | sp\|P0A218\|MERP_ENTCL | 100 | 91 | 0 | 0 | 1 | 91 | 1 | 91 | 9,90E-49 | 182 | 100 | sp\|P0A218\|MERP_ENTCL |
| 835_plasmid_0 | merR | *Phytobacter diazotrophicus* | Pd-PT1 | 1 | KLLPLM_0080 | BAC0689\|merR\|tr\|Q934S8\|Q934S8_THIFE | 88.742 | 151 | 17 | 0 | 1 | 151 | 1 | 151 | 1.76e-98 | 275 | 100 | BAC0689\|merR\|tr\|Q934S8\|Q934S8_THIFE |
| 835_plasmid_0 | merT | *Phytobacter diazotrophicus* | Pd-PT1 | 1 | KLLPLM_0081 | sp\|P94700\|MERT_ENTAG | 100 | 120 | 0 | 0 | 2 | 121 | 7 | 126 | 2.75e-84 | 237 | 99 | sp\|P94700\|MERT_ENTAG |
| 835_chromosome | acrA | *Phytobacter diazotrophicus* | Pd-PT1 | | HJMDOG_02751 | BAC0005\|acrA\|sp\|P0AE06\|ACRA_ECOLI | 84.171 | 398 | 62 | 1 | 1 | 398 | 1 | 397 | 0 | 642 | 100 | BAC0005\|acrA\|sp\|P0AE06\|ACRA_ECOLI |
| 835_chromosome | acrB | *Phytobacter diazotrophicus* | Pd-PT1 | | HJMDOG_02752 | BAC0006\|acrB\|sp\|P31224\|ACRB_ECOLI | 89.228 | 1049 | 113 | 0 | 1 | 1049 | 1 | 1049 | 0 | 1907 | 100 | BAC0006\|acrB\|sp\|P31224\|ACRB_ECOLI |
| 835_chromosome | acrD | *Phytobacter diazotrophicus* | Pd-PT1 | | HJMDOG_03383 | BAC0563\|acrD\|tr\|Q8ZN77\|Q8ZN77_SALTY | 90.725 | 1035 | 96 | 0 | 1 | 1035 | 1 | 1035 | 0 | 1945 | 99 | BAC0563\|acrD\|tr\|Q8ZN77\|Q8ZN77_SALTY |
| 835_chromosome | actP/yjcG | *Phytobacter diazotrophicus* | Pd-PT1 | | HJMDOG_04894 | BAC0564\|actP/yjcG\|sp\|P32705\|ACTP_ECOL | 90.71 | 549 | 51 | 0 | 1 | 549 | 1 | 549 | 0 | 1009 | 100 | BAC0564\|actP/yjcG\|sp\|P32705\|ACTP_ECOLI |
| 835_chromosome | arsB | *Phytobacter diazotrophicus* | Pd-PT1 | | HJMDOG_03683 | BAC0577\|arsB\|sp\|P74985\|ARSB_YEREN | 90.443 | 429 | 41 | 0 | 1 | 429 | 1 | 429 | 0 | 769 | 100 | BAC0577\|arsB\|sp\|P74985\|ARSB_YEREN |
| 835_chromosome | arsC | *Phytobacter diazotrophicus* | Pd-PT1 | | HJMDOG_02113 | BAC0584\|arsC\|sp\|O50595\|ARSC_ACIMA | 92.199 | 141 | 11 | 0 | 1 | 141 | 1 | 141 | 3,26E-80 | 269 | 100 | BAC0584\|arsC\|sp\|O50595\|ARSC_ACIMA |
| 835_chromosome | arsC | *Phytobacter diazotrophicus* | Pd-PT1 | | HJMDOG_03684 | BAC0584\|arsC\|sp\|O50595\|ARSC_ACIMA | 83.688 | 141 | 23 | 0 | 1 | 141 | 1 | 141 | 3,01E-75 | 256 | 100 | BAC0584\|arsC\|sp\|O50595\|ARSC_ACIMA |
| 835_chromosome | arsH | *Phytobacter diazotrophicus* | Pd-PT1 | | HJMDOG_03681 | BAC0034\|arsH\|tr\|E8PS81\|E8PS81_YERPE | 92.241 | 232 | 18 | 0 | 1 | 232 | 1 | 232 | 7,10E-150 | 450 | 100 | BAC0034\|arsH\|tr\|E8PS81\|E8PS81_YERPE |
| 835_chromosome | arsR | *Phytobacter diazotrophicus* | Pd-PT1 | | HJMDOG_03682 | BAC0588\|arsR\|tr\|P74986\|P74986_YEREN | 82.178 | 101 | 17 | 1 | 1 | 100 | 1 | 101 | 9.43e-59 | 172 | 94 | BAC0588\|arsR\|tr\|P74986\|P74986_YEREN |
| 835_chromosome | baeR | *Phytobacter diazotrophicus* | Pd-PT1 | | HJMDOG_01721 | BAC0039\|baeR\|sp\|P69228\|BAER_ECOLI | 93.75 | 240 | 15 | 0 | 1 | 240 | 1 | 240 | 7,63E-154 | 461 | 100 | BAC0039\|baeR\|sp\|P69228\|BAER_ECOLI |
| 835_chromosome | bcr | *Phytobacter diazotrophicus* | Pd-PT1 | | HJMDOG_00784 | BAC0041\|bcr\|sp\|P28246\|BCR_ECOLI | 85.859 | 396 | 56 | 0 | 1 | 396 | 1 | 396 | 0 | 662 | 99 | BAC0041\|bcr\|sp\|P28246\|BCR_ECOLI |
| 835_chromosome | bhsA/ycfR/com | *Phytobacter diazotrophicus* | Pd-PT1 | | HJMDOG_04080 | BAC0049\|bhsA/ycfR/comC\|sp\|P0AB40\|BHSA | 81.176 | 85 | 16 | 0 | 1 | 85 | 1 | 85 | 2,21E-31 | 141 | 100 | BAC0049\|bhsA/ycfR/comC\|sp\|P0AB40\|BHSA_ |
| 835_chromosome | copA | *Phytobacter diazotrophicus* | Pd-PT1 | | HJMDOG_02730 | BAC0725\|copA\|sp\|Q59385\|COPA_ECOLI | 85.252 | 834 | 122 | 1 | 1 | 833 | 1 | 834 | 0 | 1394 | 100 | BAC0725\|copA\|sp\|Q59385\|COPA_ECOLI |
| 835_chromosome | corA | *Phytobacter diazotrophicus* | Pd-PT1 | | HJMDOG_01384 | BAC0641\|corA\|sp\|P0A2R8\|CORA_SALTY | 95.253 | 316 | 15 | 0 | 1 | 316 | 1 | 316 | 0 | 616 | 100 | BAC0641\|corA\|sp\|P0A2R8\|CORA_SALTY |
| 835_chromosome | corC | *Phytobacter diazotrophicus* | Pd-PT1 | | HJMDOG_01536 | BAC0088\|corC\|sp\|P0A2L3\|CORC_SALTY | 93.836 | 292 | 17 | 1 | 1 | 291 | 1 | 292 | 0 | 529 | 100 | BAC0088\|corC\|sp\|P0A2L3\|CORC_SALTY |
| 835_chromosome | corD | *Phytobacter diazotrophicus* | Pd-PT1 | | HJMDOG_05247 | BAC0644\|corD\|sp\|Q56017\|APAG_SALTY | 84.8 | 125 | 19 | 0 | 1 | 125 | 1 | 125 | 2.34e-77 | 220 | 100 | BAC0644\|corD\|sp\|Q56017\|APAG_SALTY |
| 835_chromosome | cpxA | *Phytobacter diazotrophicus* | Pd-PT1 | | HJMDOG_02221 | BAC0532\|cpxA\|tr\|C4WZK5\|C4WZK5_KLEPN | 94.53 | 457 | 25 | 0 | 1 | 457 | 1 | 457 | 0 | 822 | 100 | BAC0532\|cpxA\|tr\|C4WZK5\|C4WZK5_KLEPN |
| 835_chromosome | cpxR | *Phytobacter diazotrophicus* | Pd-PT1 | | HJMDOG_02222 | BAC0533\|cpxR\|tr\|C4WZK6\|C4WZK6_KLEPN | 96.121 | 232 | 9 | 0 | 1 | 232 | 1 | 232 | 4.62e-155 | 425 | 100 | BAC0533\|cpxR\|tr\|C4WZK6\|C4WZK6_KLEPN |
| 835_chromosome | cueR/ybbI | *Phytobacter diazotrophicus* | Pd-PT1 | | HJMDOG_02688 | BAC0105\|cueR/ybbI\|sp\|P0A9G4\|CUER_ECO | 84.328 | 134 | 21 | 0 | 1 | 134 | 1 | 134 | 2.71e-86 | 243 | 97 | BAC0105\|cueR/ybbI\|sp\|P0A9G4\|CUER_ECOL |
| 835_chromosome | cutA | *Phytobacter diazotrophicus* | Pd-PT1 | | HJMDOG_01643 | BAC0113\|cutA\|sp\|P69488\|CUTA_ECOLI | 80.392 | 102 | 20 | 0 | 6 | 107 | 11 | 112 | 8.94e-61 | 177 | 95 | BAC0113\|cutA\|sp\|P69488\|CUTA_ECOLI |
| 835_chromosome | cutE/lnt | *Phytobacter diazotrophicus* | Pd-PT1 | | HJMDOG_01535 | BAC0115\|cutE/lnt\|sp\|P23930\|LNT_ECOLI | 83.398 | 512 | 85 | 0 | 1 | 512 | 1 | 512 | 0 | 882 | 100 | BAC0115\|cutE/lnt\|sp\|P23930\|LNT_ECOLI |
| 835_chromosome | dsbA | *Phytobacter diazotrophicus* | Pd-PT1 | | HJMDOG_02161 | BAC0136\|dsbA\|sp\|P0AEG4\|DSBA_ECOLI | 80.769 | 208 | 39 | 1 | 1 | 207 | 1 | 208 | 3,51E-114 | 360 | 100 | BAC0136\|dsbA\|sp\|P0AEG4\|DSBA_ECOLI |
| 835_chromosome | dsbB | *Phytobacter diazotrophicus* | Pd-PT1 | | HJMDOG_00569 | BAC0137\|dsbB\|sp\|P0A6M2\|DSBB_ECOLI | 82.955 | 176 | 30 | 0 | 1 | 176 | 1 | 176 | 1.18e-112 | 313 | 100 | BAC0137\|dsbB\|sp\|P0A6M2\|DSBB_ECOLI |
| 835_chromosome | dsbC | *Phytobacter diazotrophicus* | Pd-PT1 | | HJMDOG_03079 | BAC0138\|dsbC\|sp\|P0AEG6\|DSBC_ECOLI | 82.278 | 237 | 41 | 1 | 1 | 237 | 1 | 236 | 5,42E-135 | 412 | 100 | BAC0138\|dsbC\|sp\|P0AEG6\|DSBC_ECOLI |
| 835_chromosome | emmdR | *Phytobacter diazotrophicus* | Pd-PT1 | | HJMDOG_05542 | BAC0146\|emmdR\|tr\|D5CJ69\|D5CJ69_ENTC | 89.542 | 459 | 48 | 0 | 1 | 459 | 1 | 459 | 0 | 825 | 99 | BAC0146\|emmdR\|tr\|D5CJ69\|D5CJ69_ENTCC |
| 835_chromosome | emrA | *Phytobacter diazotrophicus* | Pd-PT1 | | HJMDOG_01472 | BAC0147\|emrA\|sp\|P27303\|EMRA_ECOLI | 83.077 | 390 | 66 | 0 | 1 | 390 | 1 | 390 | 0 | 659 | 100 | BAC0147\|emrA\|sp\|P27303\|EMRA_ECOLI |
| 835_chromosome | emrB | *Phytobacter diazotrophicus* | Pd-PT1 | | HJMDOG_01471 | BAC0148\|emrB\|sp\|P0AEJ0\|EMRB_ECOLI | 94.024 | 502 | 30 | 0 | 1 | 502 | 1 | 502 | 0 | 939 | 98 | BAC0148\|emrB\|sp\|P0AEJ0\|EMRB_ECOLI |
| 835_chromosome | emrD | *Phytobacter diazotrophicus* | Pd-PT1 | | HJMDOG_02937 | BAC0149\|emrD\|sp\|P31442\|EMRD_ECOLI | 82.308 | 390 | 69 | 0 | 1 | 390 | 1 | 390 | 0 | 566 | 94 | BAC0149\|emrD\|sp\|P31442\|EMRD_ECOLI |
| 835_chromosome | emrR | *Phytobacter diazotrophicus* | Pd-PT1 | | HJMDOG_01473 | BAC0559\|emrR\|sp\|P0ACR9\|MPRA_ECOLI | 91.429 | 175 | 15 | 0 | 1 | 175 | 1 | 175 | 1,52E-105 | 335 | 99 | BAC0559\|emrR\|sp\|P0ACR9\|MPRA_ECOLI |
| 835_chromosome | fabI | *Phytobacter diazotrophicus* | Pd-PT1 | | HJMDOG_03822 | BAC0156\|fabI\|sp\|P0AEK4\|FABI_ECOLI | 93.893 | 262 | 16 | 0 | 1 | 262 | 1 | 262 | 0 | 510 | 100 | BAC0156\|fabI\|sp\|P0AEK4\|FABI_ECOLI |
| 835_chromosome | fieF/yiip | *Phytobacter diazotrophicus* | Pd-PT1 | | HJMDOG_02224 | BAC0167\|fieF/yiip\|sp\|P69380\|FIEF_ECOLI | 88.356 | 292 | 34 | 0 | 1 | 292 | 1 | 292 | 0 | 516 | 99 | BAC0167\|fieF/yiip\|sp\|P69380\|FIEF_ECOLI |
| 835_chromosome | glpF | *Phytobacter diazotrophicus* | Pd-PT1 | | HJMDOG_02237 | BAC0181\|glpF\|sp\|P0AER0\|GLPF_ECOLI | 89.362 | 282 | 29 | 1 | 1 | 282 | 1 | 281 | 0 | 515 | 100 | BAC0181\|glpF\|sp\|P0AER0\|GLPF_ECOLI |
| 835_chromosome | ibpA | *Phytobacter diazotrophicus* | Pd-PT1 | | HJMDOG_02947 | BAC0194\|ibpA\|sp\|P0C054\|IBPA_ECOLI | 94.161 | 137 | 8 | 0 | 1 | 137 | 1 | 137 | 9,34E-80 | 265 | 100 | BAC0194\|ibpA\|sp\|P0C054\|IBPA_ECOLI |
| 835_chromosome | ibpB | *Phytobacter diazotrophicus* | Pd-PT1 | | HJMDOG_02946 | BAC0195\|ibpB\|sp\|P0C058\|IBPB_ECOLI | 80.986 | 142 | 27 | 0 | 1 | 142 | 1 | 142 | 2,54E-70 | 244 | 100 | BAC0195\|ibpB\|sp\|P0C058\|IBPB_ECOLI |
| 835_chromosome | iclR | *Phytobacter diazotrophicus* | Pd-PT1 | | HJMDOG_04822 | BAC0196\|iclR\|sp\|P16528\|ICLR_ECOLI | 87.591 | 274 | 34 | 0 | 1 | 274 | 1 | 274 | 0 | 497 | 99 | BAC0196\|iclR\|sp\|P16528\|ICLR_ECOLI |
| 835_chromosome | kexD | *Phytobacter diazotrophicus* | Pd-PT1 | | HJMDOG_00105 | BAC0492\|kexD\|tr\|A6TA71\|A6TA71_KLEP7 | 85.921 | 1037 | 146 | 0 | 1 | 1037 | 1 | 1037 | 0 | 1835 | 99 | BAC0492\|kexD\|tr\|A6TA71\|A6TA71_KLEP7 |
| 835_chromosome | kpnE | *Phytobacter diazotrophicus* | Pd-PT1 | | HJMDOG_02093 | BAC0476\|kpnE\|tr\|C4X7Z3\|C4X7Z3_KLEPN | 81.667 | 120 | 22 | 0 | 1 | 120 | 1 | 120 | 1.63e-65 | 189 | 100 | BAC0476\|kpnE\|tr\|C4X7Z3\|C4X7Z3_KLEPN |
| 835_chromosome | kpnF | *Phytobacter diazotrophicus* | Pd-PT1 | | HJMDOG_02092 | BAC0477\|kpnF\|tr\|C4X7Z4\|C4X7Z4_KLEPN | 83.486 | 109 | 18 | 0 | 1 | 109 | 1 | 109 | 6.4e-63 | 182 | 100 | BAC0477\|kpnF\|tr\|C4X7Z4\|C4X7Z4_KLEPN |
| 835_chromosome | kpnO | *Phytobacter diazotrophicus* | Pd-PT1 | | HJMDOG_00765 | BAC0529\|kpnO\|tr\|C4XBC3\|C4XBC3_KLEPN | 82.4 | 375 | 54 | 3 | 1 | 373 | 1 | 365 | 0 | 606 | 100 | BAC0529\|kpnO\|tr\|C4XBC3\|C4XBC3_KLEPN |
| 835_chromosome | marA | *Phytobacter diazotrophicus* | Pd-PT1 | | HJMDOG_01083 | BAC0560\|marA\|sp\|P0ACH5\|MARA_ECOLI | 92.126 | 127 | 10 | 0 | 1 | 127 | 1 | 127 | 2,63E-71 | 245 | 100 | BAC0560\|marA\|sp\|P0ACH5\|MARA_ECOLI |
| 835_chromosome | marR | *Phytobacter diazotrophicus* | Pd-PT1 | | HJMDOG_01082 | BAC0561\|marR\|sp\|P27245\|MARR_ECOLI | 86.806 | 144 | 19 | 0 | 11 | 154 | 1 | 144 | 8.17e-94 | 263 | 94 | BAC0561\|marR\|sp\|P27245\|MARR_ECOLI |
| 835_chromosome | mdfA/cmr | *Phytobacter diazotrophicus* | Pd-PT1 | | HJMDOG_03927 | BAC0208\|mdfA/cmr\|sp\|P0AEY8\|MDFA_ECO | 87.286 | 409 | 52 | 0 | 1 | 409 | 1 | 409 | 0 | 716 | 99 | BAC0208\|mdfA/cmr\|sp\|P0AEY8\|MDFA_ECOL |
| 835_chromosome | mdtB/yegN | *Phytobacter diazotrophicus* | Pd-PT1 | | HJMDOG_01725 | BAC0211\|mdtB/yegN\|sp\|P76398\|MDTB_ECO | 90.192 | 1040 | 102 | 0 | 1 | 1040 | 1 | 1040 | 0 | 1837 | 100 | BAC0211\|mdtB/yegN\|sp\|P76398\|MDTB_ECOL |
| 835_chromosome | mdtC/yegO | *Phytobacter diazotrophicus* | Pd-PT1 | | HJMDOG_01724 | BAC0212\|mdtC/yegO\|sp\|P76399\|MDTC_ECO | 89.561 | 1025 | 107 | 0 | 1 | 1025 | 1 | 1025 | 0 | 1819 | 100 | BAC0212\|mdtC/yegO\|sp\|P76399\|MDTC_ECO |
| 835_chromosome | mdtG/yceE | *Phytobacter diazotrophicus* | Pd-PT1 | | HJMDOG_04143 | BAC0215\|mdtG/yceE\|sp\|P25744\|MDTG_ECO | 83.168 | 404 | 68 | 0 | 2 | 405 | 5 | 408 | 0 | 660 | 99 | BAC0215\|mdtG/yceE\|sp\|P25744\|MDTG_ECO |
| 835_chromosome | mdtK/ydhE | *Phytobacter diazotrophicus* | Pd-PT1 | | HJMDOG_04360 | BAC0218\|mdtK/ydhE\|sp\|P37340\|MDTK_ECO | 89.278 | 457 | 49 | 0 | 1 | 457 | 1 | 457 | 0 | 814 | 100 | BAC0218\|mdtK/ydhE\|sp\|P37340\|MDTK_ECOL |

| | | | | | | | | | | | | | | | | | |
|---|---|---|---|---|---|---|---|---|---|---|---|---|---|---|---|---|---|
| 835_chromosome | mgtA | *Phytobacter diazotrophicus* | Pd-PT1 | HJMDOG_02893 | BAC0087\|mgtA\|sp\|P0ABB8\|ATMA_ECOLI | 85.128 | 901 | 131 | 1 | 1 | 901 | 1 | 898 | 0 | 1600 | 100 | BAC0087\|mgtA\|sp\|P0ABB8\|ATMA_ECOLI |
| 835_chromosome | mntH/yfeP | *Phytobacter diazotrophicus* | Pd-PT1 | HJMDOG_04583 | BAC0251\|mntH/yfeP\|sp\|P0A769\|MNTH_ECO | 90.291 | 412 | 40 | 0 | 1 | 412 | 1 | 412 | 0 | 731 | 100 | BAC0251\|mntH/yfeP\|sp\|P0A769\|MNTH_ECOL |
| 835_chromosome | mntP/yebN | *Phytobacter diazotrophicus* | Pd-PT1 | HJMDOG_02403 | BAC0252\|mntP/yebN\|sp\|P76264\|MNTP_ECO | 82.796 | 186 | 32 | 0 | 1 | 186 | 1 | 186 | 2.72e-113 | 316 | 99 | BAC0252\|mntP/yebN\|sp\|P76264\|MNTP_ECO |
| 835_chromosome | mntR | *Phytobacter diazotrophicus* | Pd-PT1 | HJMDOG_04637 | BAC0253\|mntR\|sp\|P0A9F1\|MNTR_ECOLI | 89.542 | 153 | 15 | 1 | 1 | 152 | 1 | 153 | 6,73E-81 | 269 | 97 | BAC0253\|mntR\|sp\|P0A9F1\|MNTR_ECOLI |
| 835_chromosome | modA | *Phytobacter diazotrophicus* | Pd-PT1 | HJMDOG_04695 | BAC0609\|modA\|sp\|P37329\|MODA_ECOLI | 83.529 | 255 | 42 | 0 | 1 | 255 | 1 | 255 | 6.3e-160 | 439 | 99 | BAC0609\|modA\|sp\|P37329\|MODA_ECOLI |
| 835_chromosome | modB | *Phytobacter diazotrophicus* | Pd-PT1 | HJMDOG_04694 | BAC0610\|modB\|sp\|P0AF01\|MODB_ECOLI | 91.703 | 229 | 19 | 0 | 1 | 229 | 1 | 229 | 1.23e-140 | 388 | 100 | BAC0610\|modB\|sp\|P0AF01\|MODB_ECOLI |
| 835_chromosome | modC | *Phytobacter diazotrophicus* | Pd-PT1 | HJMDOG_04693 | BAC0611\|modC\|sp\|P09833\|MODC_ECOLI | 85.795 | 352 | 50 | 0 | 1 | 352 | 1 | 352 | 0 | 583 | 100 | BAC0611\|modC\|sp\|P09833\|MODC_ECOLI |
| 835_chromosome | modE | *Phytobacter diazotrophicus* | Pd-PT1 | HJMDOG_04698 | BAC0608\|modE\|sp\|P0A9G8\|MODE_ECOLI | 82.061 | 262 | 47 | 0 | 1 | 262 | 1 | 262 | 1.69e-141 | 393 | 100 | BAC0608\|modE\|sp\|P0A9G8\|MODE_ECOLI |
| 835_chromosome | nfsA | *Phytobacter diazotrophicus* | Pd-PT1 | HJMDOG_03943 | BAC0540\|nfsA\|sp\|P17117\|NFSA_ECOLI | 81.667 | 240 | 44 | 0 | 1 | 240 | 1 | 240 | 3,13E-128 | 398 | 100 | BAC0540\|nfsA\|sp\|P17117\|NFSA_ECOLI |
| 835_chromosome | nikA | *Phytobacter diazotrophicus* | Pd-PT1 | HJMDOG_02293 | BAC0270\|nikA\|sp\|P33590\|NIKA_ECOLI | 80.88 | 523 | 100 | 0 | 1 | 523 | 2 | 524 | 0 | 899 | 100 | BAC0270\|nikA\|sp\|P33590\|NIKA_ECOLI |
| 835_chromosome | nikB | *Phytobacter diazotrophicus* | Pd-PT1 | HJMDOG_02294 | BAC0271\|nikB\|sp\|P33591\|NIKB_ECOLI | 84.076 | 314 | 50 | 0 | 1 | 314 | 1 | 314 | 0 | 548 | 100 | BAC0271\|nikB\|sp\|P33591\|NIKB_ECOLI |
| 835_chromosome | nikC | *Phytobacter diazotrophicus* | Pd-PT1 | HJMDOG_02295 | BAC0272\|nikC\|sp\|P0AFA9\|NIKC_ECOLI | 84.477 | 277 | 43 | 0 | 1 | 277 | 1 | 277 | 5.59e-163 | 449 | 100 | BAC0272\|nikC\|sp\|P0AFA9\|NIKC_ECOLI |
| 835_chromosome | nikR | *Phytobacter diazotrophicus* | Pd-PT1 | HJMDOG_02298 | BAC0275\|nikR\|sp\|P0A6Z6\|NIKR_ECOLI | 81.818 | 132 | 24 | 0 | 1 | 132 | 1 | 132 | 2.55e-68 | 198 | 89 | BAC0275\|nikR\|sp\|P0A6Z6\|NIKR_ECOLI |
| 835_chromosome | oqxA | *Phytobacter diazotrophicus* | Pd-PT1 | HJMDOG_05138 | BAC0294\|oqxA\|tr\|Q69HW3\|Q69HW3_ECOL | 90.537 | 391 | 37 | 0 | 1 | 391 | 1 | 391 | 0 | 684 | 100 | BAC0294\|oqxA\|tr\|Q69HW3\|Q69HW3_ECOLX |
| 835_chromosome | oqxB | *Phytobacter diazotrophicus* | Pd-PT1 | HJMDOG_05137 | BAC0295\|oqxB\|tr\|Q69HW2\|Q69HW2_ECOL | 96.952 | 1050 | 32 | 0 | 1 | 1050 | 1 | 1050 | 0 | 2056 | 100 | BAC0295\|oqxB\|tr\|Q69HW2\|Q69HW2_ECOLX |
| 835_chromosome | ostA/lptD | *Phytobacter diazotrophicus* | Pd-PT1 | HJMDOG_05243 | BAC0296\|ostA/lptD\|sp\|P31554\|LPTD_ECOLI | 82.398 | 784 | 134 | 3 | 9 | 788 | 1 | 784 | 0 | 1366 | 99 | BAC0296\|ostA/lptD\|sp\|P31554\|LPTD_ECOLI |
| 835_chromosome | oxyRkp | *Phytobacter diazotrophicus* | Pd-PT1 | HJMDOG_02273 | BAC0536\|oxyRkp\|tr\|C4WZN6\|C4WZN6_KLE | 97.705 | 305 | 7 | 0 | 1 | 305 | 1 | 305 | 0 | 611 | 100 | BAC0536\|oxyRkp\|tr\|C4WZN6\|C4WZN6_KLEP |
| 835_chromosome | pcoA | *Phytobacter diazotrophicus* | Pd-PT1 | HJMDOG_00205 | BAC0303\|pcoA\|sp\|Q47452\|PCOA_ECOLX | 100 | 605 | 0 | 0 | 1 | 605 | 1 | 605 | 0 | 1255 | 100 | BAC0303\|pcoA\|sp\|Q47452\|PCOA_ECOLX |
| 835_chromosome | pcoB | *Phytobacter diazotrophicus* | Pd-PT1 | HJMDOG_00206 | BAC0304\|pcoB\|sp\|Q47453\|PCOB_ECOLX | 100 | 296 | 0 | 0 | 3 | 298 | 1 | 296 | 0 | 609 | 99 | BAC0304\|pcoB\|sp\|Q47453\|PCOB_ECOLX |
| 835_chromosome | pcoC | *Phytobacter diazotrophicus* | Pd-PT1 | HJMDOG_00207 | BAC0305\|pcoC\|sp\|Q47454\|PCOC_ECOLX | 100 | 126 | 0 | 0 | 1 | 126 | 1 | 126 | 1,04E-75 | 256 | 100 | BAC0305\|pcoC\|sp\|Q47454\|PCOC_ECOLX |
| 835_chromosome | pcoD | *Phytobacter diazotrophicus* | Pd-PT1 | HJMDOG_00208 | BAC0306\|pcoD\|sp\|Q47455\|PCOD_ECOLX | 99.676 | 309 | 1 | 0 | 1 | 309 | 1 | 309 | 0 | 611 | 100 | BAC0306\|pcoD\|sp\|Q47455\|PCOD_ECOLX |
| 835_chromosome | pcoE | *Phytobacter diazotrophicus* | Pd-PT1 | HJMDOG_00211 | BAC0307\|pcoE\|sp\|Q47459\|PCOE_ECOLX | 90.972 | 144 | 13 | 0 | 1 | 144 | 1 | 144 | 1.94e-83 | 237 | 100 | BAC0307\|pcoE\|sp\|Q47459\|PCOE_ECOLX |
| 835_chromosome | pcoR | *Phytobacter diazotrophicus* | Pd-PT1 | HJMDOG_00209 | BAC0308\|pcoR\|sp\|Q47456\|PCOR_ECOLX | 99.558 | 226 | 1 | 0 | 1 | 226 | 1 | 226 | 4.31e-167 | 455 | 100 | BAC0308\|pcoR\|sp\|Q47456\|PCOR_ECOLX |
| 835_chromosome | pcoS | *Phytobacter diazotrophicus* | Pd-PT1 | HJMDOG_00210 | BAC0309\|pcoS\|sp\|Q47457\|PCOS_ECOLX | 98.712 | 466 | 6 | 0 | 1 | 466 | 1 | 466 | 0 | 945 | 100 | BAC0309\|pcoS\|sp\|Q47457\|PCOS_ECOLX |
| 835_chromosome | phoB | *Phytobacter diazotrophicus* | Pd-PT1 | HJMDOG_04062 | BAC0530\|phoB\|tr\|C4X6T6\|C4X6T6_KLEPN | 90.991 | 222 | 20 | 0 | 1 | 222 | 15 | 236 | 3,26E-136 | 417 | 99 | BAC0530\|phoB\|tr\|C4X6T6\|C4X6T6_KLEPN |
| 835_chromosome | phoR | *Phytobacter diazotrophicus* | Pd-PT1 | HJMDOG_04063 | BAC0531\|phoR\|tr\|C4X6T5\|C4X6T5_KLEPN | 81.59 | 478 | 87 | 1 | 1 | 477 | 5 | 482 | 0 | 827 | 99 | BAC0531\|phoR\|tr\|C4X6T5\|C4X6T5_KLEPN |
| 835_chromosome | pitA | *Phytobacter diazotrophicus* | Pd-PT1 | HJMDOG_05554 | BAC0312\|pitA\|sp\|P0AFJ7\|PITA_ECOLI | 86.172 | 499 | 68 | 1 | 1 | 498 | 1 | 499 | 0 | 848 | 100 | BAC0312\|pitA\|sp\|P0AFJ7\|PITA_ECOLI |
| 835_chromosome | pstA | *Phytobacter diazotrophicus* | Pd-PT1 | HJMDOG_02977 | BAC0315\|pstA\|sp\|P07654\|PSTA_ECOLI | 91.525 | 295 | 25 | 0 | 1 | 295 | 1 | 295 | 0 | 544 | 100 | BAC0315\|pstA\|sp\|P07654\|PSTA_ECOLI |
| 835_chromosome | pstB | *Phytobacter diazotrophicus* | Pd-PT1 | HJMDOG_02976 | BAC0316\|pstB\|sp\|P0AAH0\|PSTB_ECOLI | 97.276 | 257 | 7 | 0 | 1 | 257 | 1 | 257 | 0 | 526 | 100 | BAC0316\|pstB\|sp\|P0AAH0\|PSTB_ECOLI |
| 835_chromosome | pstC | *Phytobacter diazotrophicus* | Pd-PT1 | HJMDOG_02978 | BAC0317\|pstC\|sp\|P0AGH8\|PSTC_ECOLI | 94.984 | 319 | 16 | 0 | 1 | 319 | 1 | 319 | 0 | 594 | 100 | BAC0317\|pstC\|sp\|P0AGH8\|PSTC_ECOLI |
| 835_chromosome | pstS | *Phytobacter diazotrophicus* | Pd-PT1 | HJMDOG_02979 | BAC0318\|pstS\|sp\|P0AG82\|PSTS_ECOLI | 87.861 | 346 | 42 | 0 | 1 | 346 | 1 | 346 | 0 | 602 | 100 | BAC0318\|pstS\|sp\|P0AG82\|PSTS_ECOLI |
| 835_chromosome | rcnR/yohL | *Phytobacter diazotrophicus* | Pd-PT1 | HJMDOG_03273 | BAC0332\|rcnR/yohL\|sp\|P64530\|RCNR_ECO | 87.778 | 90 | 11 | 0 | 1 | 90 | 1 | 90 | 2,23E-39 | 161 | 100 | BAC0332\|rcnR/yohL\|sp\|P64530\|RCNR_ECOL |
| 835_chromosome | robA | *Phytobacter diazotrophicus* | Pd-PT1 | HJMDOG_05320 | BAC0334\|robA\|sp\|P0ACI0\|ROB_ECOLI | 81.315 | 289 | 54 | 0 | 1 | 289 | 1 | 289 | 2,26E-164 | 494 | 100 | BAC0334\|robA\|sp\|P0ACI0\|ROB_ECOLI |
| 835_chromosome | rpoS | *Phytobacter diazotrophicus* | Pd-PT1 | HJMDOG_00396 | BAC0335\|rpoS\|sp\|P35540\|RPOS_SHIFL | 98.788 | 330 | 4 | 0 | 1 | 330 | 1 | 330 | 0 | 652 | 100 | BAC0335\|rpoS\|sp\|P35540\|RPOS_SHIFL |
| 835_chromosome | silA | *Phytobacter diazotrophicus* | Pd-PT1 | HJMDOG_00198 | BAC0341\|silA\|sp\|Q9ZHC9\|SILA_SALTM | 99.332 | 1048 | 7 | 0 | 1 | 1048 | 1 | 1048 | 0 | 2106 | 100 | BAC0341\|silA\|sp\|Q9ZHC9\|SILA_SALTM |
| 835_chromosome | silB | *Phytobacter diazotrophicus* | Pd-PT1 | HJMDOG_00197 | BAC0342\|silB\|sp\|Q9ZHD0\|SILB_SALTM | 96.279 | 430 | 16 | 0 | 1 | 430 | 1 | 430 | 0 | 858 | 100 | BAC0342\|silB\|sp\|Q9ZHD0\|SILB_SALTM |
| 835_chromosome | silC | *Phytobacter diazotrophicus* | Pd-PT1 | HJMDOG_00195 | BAC0343\|silC\|sp\|Q9ZHD2\|SILC_SALTM | 96.746 | 461 | 15 | 0 | 1 | 461 | 1 | 461 | 0 | 908 | 100 | BAC0343\|silC\|sp\|Q9ZHD2\|SILC_SALTM |
| 835_chromosome | silE | *Phytobacter diazotrophicus* | Pd-PT1 | HJMDOG_00192 | BAC0344\|silE\|sp\|Q9Z4N3\|SILE_SALTM | 80.42 | 143 | 28 | 0 | 1 | 143 | 1 | 143 | 1.19e-84 | 239 | 100 | BAC0344\|silE\|sp\|Q9Z4N3\|SILE_SALTM |
| 835_chromosome | silF | *Phytobacter diazotrophicus* | Pd-PT1 | HJMDOG_00196 | tr\|R4WBT7\|R4WBT7_KLEPN | 97.436 | 117 | 3 | 0 | 1 | 117 | 1 | 117 | 1.37e-82 | 232 | 100 | tr\|R4WBT7\|R4WBT7_KLEPN |
| 835_chromosome | silP | *Phytobacter diazotrophicus* | Pd-PT1 | HJMDOG_00200 | BAC0346\|silP\|sp\|Q9ZHC7\|SILP_SALTM | 98.157 | 814 | 14 | 1 | 1 | 813 | 11 | 824 | 0 | 1625 | 100 | BAC0346\|silP\|sp\|Q9ZHC7\|SILP_SALTM |
| 835_chromosome | silR | *Phytobacter diazotrophicus* | Pd-PT1 | HJMDOG_00194 | BAC0347\|silR\|sp\|Q9ZHD3\|SILR_SALTM | 92.982 | 228 | 14 | 2 | 1 | 226 | 1 | 228 | 1,07E-136 | 419 | 100 | BAC0347\|silR\|sp\|Q9ZHD3\|SILR_SALTM |
| 835_chromosome | silS | *Phytobacter diazotrophicus* | Pd-PT1 | HJMDOG_00193 | BAC0348\|silS\|sp\|Q9ZHD4\|SILS_SALTM | 92.713 | 494 | 32 | 3 | 1 | 490 | 1 | 494 | 0 | 922 | 99 | BAC0348\|silS\|sp\|Q9ZHD4\|SILS_SALTM |
| 835_chromosome | smdA | *Phytobacter diazotrophicus* | Pd-PT1 | HJMDOG_02783 | BAC0353\|smdA\|tr\|A7VN01\|A7VN01_SERMA | 81.261 | 587 | 110 | 0 | 1 | 587 | 1 | 587 | 0 | 951 | 100 | BAC0353\|smdA\|tr\|A7VN01\|A7VN01_SERMA |
| 835_chromosome | sodA | *Phytobacter diazotrophicus* | Pd-PT1 | HJMDOG_02217 | BAC0368\|sodA\|sp\|P00448\|SODM_ECOLI | 97.087 | 206 | 6 | 0 | 1 | 206 | 1 | 206 | 1,32E-136 | 417 | 100 | BAC0368\|sodA\|sp\|P00448\|SODM_ECOLI |
| 835_chromosome | sodB | *Phytobacter diazotrophicus* | Pd-PT1 | HJMDOG_04371 | BAC0707\|sodB\|sp\|P0AGD3\|SODF_ECOLI | 90.674 | 193 | 18 | 0 | 1 | 193 | 1 | 193 | 2,05E-117 | 367 | 100 | BAC0707\|sodB\|sp\|P0AGD3\|SODF_ECOLI |
| 835_chromosome | soxR | *Phytobacter diazotrophicus* | Pd-PT1 | HJMDOG_04884 | BAC0370\|soxR\|sp\|P0ACS2\|SOXR_ECOLI | 88.816 | 152 | 17 | 0 | 1 | 152 | 1 | 152 | 7,89E-86 | 281 | 100 | BAC0370\|soxR\|sp\|P0ACS2\|SOXR_ECOLI |
| 835_chromosome | soxS | *Phytobacter diazotrophicus* | Pd-PT1 | HJMDOG_04883 | BAC0371\|soxS\|sp\|P0A9E2\|SOXS_ECOLI | 90.476 | 105 | 10 | 0 | 1 | 105 | 1 | 105 | 3.8e-69 | 197 | 98 | BAC0371\|soxS\|sp\|P0A9E2\|SOXS_ECOLI |
| 835_chromosome | sugE | *Phytobacter diazotrophicus* | Pd-PT1 | HJMDOG_01658 | BAC0378\|sugE\|sp\|P69937\|SUGE_ECOLI | 87.5 | 104 | 13 | 0 | 1 | 104 | 1 | 104 | 3.32e-59 | 172 | 99 | BAC0378\|sugE\|sp\|P69937\|SUGE_ECOLI |
| 835_chromosome | tolC | *Phytobacter diazotrophicus* | Pd-PT1 | HJMDOG_03465 | BAC0393\|tolC\|sp\|P02930\|TOLC_ECOLI | 86.57 | 484 | 61 | 2 | 1 | 480 | 1 | 484 | 0 | 825 | 99 | BAC0393\|tolC\|sp\|P02930\|TOLC_ECOLI |
| 835_chromosome | ychH | *Phytobacter diazotrophicus* | Pd-PT1 | HJMDOG_03677 | BAC0434\|ychH\|sp\|P0AB49\|YCHH_ECOLI | 88.043 | 92 | 10 | 1 | 1 | 91 | 1 | 92 | 9,57E-32 | 140 | 100 | BAC0434\|ychH\|sp\|P0AB49\|YCHH_ECOLI |
| 835_chromosome | yieF | *Phytobacter diazotrophicus* | Pd-PT1 | HJMDOG_02969 | BAC0541\|yieF\|sp\|P0AGE6\|YIEF_ECOLI | 86.631 | 187 | 25 | 0 | 1 | 187 | 1 | 187 | 2.32e-122 | 338 | 99 | BAC0541\|yieF\|sp\|P0AGE6\|YIEF_ECOLI |
| 835_chromosome | zntR/yhdM | *Phytobacter diazotrophicus* | Pd-PT1 | HJMDOG_00610 | BAC0462\|zntR/yhdM\|sp\|P0ACS5\|ZNTR_ECO | 86.861 | 137 | 18 | 0 | 1 | 137 | 1 | 137 | 9.85e-90 | 252 | 99 | BAC0462\|zntR/yhdM\|sp\|P0ACS5\|ZNTR_ECO |
| 835_chromosome | znuB/yebI | *Phytobacter diazotrophicus* | Pd-PT1 | HJMDOG_02448 | BAC0464\|znuB/yebI\|sp\|P39832\|ZNUB_ECOL | 93.103 | 261 | 18 | 0 | 1 | 261 | 1 | 261 | 2,35E-158 | 476 | 100 | BAC0464\|znuB/yebI\|sp\|P39832\|ZNUB_ECOLI |
| 835_chromosome | znuC/yebM | *Phytobacter diazotrophicus* | Pd-PT1 | HJMDOG_02447 | BAC0465\|znuC/yebM\|sp\|P0A9X1\|ZNUC_EC | 88 | 250 | 30 | 0 | 1 | 250 | 1 | 250 | 2,53E-148 | 450 | 99 | BAC0465\|znuC/yebM\|sp\|P0A9X1\|ZNUC_ECO |
| 835_chromosome | zraR/hydH | *Phytobacter diazotrophicus* | Pd-PT1 | HJMDOG_00320 | BAC0467\|zraR/hydH\|sp\|P14375\|ZRAR_ECO | 83.296 | 443 | 72 | 1 | 1 | 443 | 1 | 441 | 0 | 745 | 100 | BAC0467\|zraR/hydH\|sp\|P14375\|ZRAR_ECOL |
| 835_chromosome | zupT/ygiE | *Phytobacter diazotrophicus* | Pd-PT1 | HJMDOG_03469 | BAC0469\|zupT/ygiE\|sp\|P0A8H3\|ZUPT_ECO | 88.803 | 259 | 27 | 1 | 1 | 259 | 1 | 257 | 9,00E-142 | 431 | 100 | BAC0469\|zupT/ygiE\|sp\|P0A8H3\|ZUPT_ECOL |
| 835_chromosome | zur/yjbK | *Phytobacter diazotrophicus* | Pd-PT1 | HJMDOG_04863 | BAC0470\|zur/yjbK\|sp\|P0AC51\|ZUR_ECOLI | 88.304 | 171 | 20 | 0 | 1 | 171 | 1 | 171 | 2.17e-114 | 317 | 100 | BAC0470\|zur/yjbK\|sp\|P0AC51\|ZUR_ECOLI |

**Supplementary Table 3. Antimicrobial resistance genes identified using AMRfinderplus.**

| Sequence_ID | Species | PT | PG | Gene | Contig id | Start | Stop | Strand | Element name | Scope | Type | Subtype | Class | Subclass | Method | Target length | Reference sequ | % Coverage of r | % Identity to ref | Alignment lengt | Closest referenc | Closest reference name |
|---|---|---|---|---|---|---|---|---|---|---|---|---|---|---|---|---|---|---|---|---|---|---|
| 10218_chromosome | *Phytobacter ursingii* | Pu-PT4e | | hsp20 | S48110_KC:i:1254352 | 1662 | 2228 | + | small heat shock protein sHSP20 | plus | STRESS | HEAT | NA | NA | EXACTX | 189 | 189 | 100 | 100 | 189 | CDY80020.1 | small heat shock protein sHSP20 |
| 10218_chromosome | *Phytobacter ursingii* | Pu-PT4e | | clpK | S48110_KC:i:1254352 | 2337 | 5123 | + | heat shock survival AAA family AT | plus | STRESS | HEAT | NA | NA | BLASTX | 929 | 949 | 97,89 | 99,25 | 929 | ASF80763.1 | heat shock survival AAA family ATPase ClpK |
| 10218_chromosome | *Phytobacter ursingii* | Pu-PT4e | | fieF | S65478_KC:i:17274262 | 55652 | 56524 | - | CDF family cation-efflux transpor | plus | STRESS | METAL | NA | NA | BLASTX | 291 | 300 | 97 | 87,97 | 291 | BAB89353.1 | CDF family cation-efflux transporter FieF |
| 10218_plasmid_0 | *Phytobacter ursingii* | Pu-PT4e | 18 | merR | S35210_KC:i:2055060 | 353 | 778 | - | mercury resistance transcriptiona | plus | STRESS | METAL | MERCURY | MERCURY | BLASTX | 142 | 144 | 98,61 | 92,96 | 142 | CAA77320.1 | mercury resistance transcriptional regulator MerR |
| 10218_plasmid_0 | *Phytobacter ursingii* | Pu-PT4e | 18 | merT | S35210_KC:i:2055060 | 883 | 1227 | + | mercuric transport protein MerT | plus | STRESS | METAL | MERCURY | MERCURY | BLASTX | 115 | 116 | 99,14 | 99,13 | 115 | CAA70196.1 | mercuric transport protein MerT |
| 10218_plasmid_0 | *Phytobacter ursingii* | Pu-PT4e | 18 | merA | S35210_KC:i:2055060 | 2013 | 3695 | + | mercury(II) reductase | plus | STRESS | METAL | MERCURY | MERCURY | BLASTX | 561 | 561 | 100 | 93,23 | 561 | ACU65296.1 | mercury(II) reductase |
| 10218_plasmid_0 | *Phytobacter ursingii* | Pu-PT4e | 18 | merD | S35210_KC:i:2055060 | 3716 | 4078 | + | mercury resistance co-regulator M | plus | STRESS | METAL | MERCURY | MERCURY | BLASTX | 121 | 121 | 100 | 90,08 | 121 | AAC38221.1 | mercury resistance co-regulator MerD |
| 10218_plasmid_0 | *Phytobacter ursingii* | Pu-PT4e | 18 | merE | S35210_KC:i:2055060 | 4078 | 4311 | + | broad-spectrum mercury transpor | plus | STRESS | METAL | MERCURY | MERCURY | BLASTX | 78 | 78 | 100 | 96,15 | 78 | AAC38236.1 | broad-spectrum mercury transporter MerE |
| 10218_plasmid_0 | *Phytobacter ursingii* | Pu-PT4e | 18 | aph(3')-Ia | S35270_KC:i:484054 | 1283 | 2095 | - | aminoglycoside O-phosphotransf | core | AMR | AMR | AMINOGLYCOSIDE | KANAMYCIN | BLASTX | 271 | 271 | 100 | 99,26 | 271 | WP_000018329. | aminoglycoside O-phosphotransferase APH(3')-Ia |
| 10218_plasmid_0 | *Phytobacter ursingii* | Pu-PT4e | 18 | merC | S67153_KC:i:1401974 | 4469 | 4888 | - | organomercurial transporter MerC | plus | STRESS | METAL | MERCURY | ORGANOMERCURY | EXACTX | 140 | 140 | 100 | 100 | 140 | AAC33908.1 | organomercurial transporter MerC |
| 10218_plasmid_0 | *Phytobacter ursingii* | Pu-PT4e | 18 | merP | S67153_KC:i:1401974 | 4927 | 5199 | - | mercury resistance system peripl | plus | STRESS | METAL | MERCURY | MERCURY | BLASTX | 91 | 91 | 100 | 90,11 | 91 | AAC38219.1 | mercury resistance system periplasmic binding protein MerP |
| 10218_plasmid_0 | *Phytobacter ursingii* | Pu-PT4e | 18 | merT | S67153_KC:i:1401974 | 5216 | 5563 | - | mercuric transport protein MerT | plus | STRESS | METAL | MERCURY | MERCURY | EXACTX | 116 | 116 | 100 | 100 | 116 | AAB59075.1 | mercuric transport protein MerT |
| 10218_plasmid_0 | *Phytobacter ursingii* | Pu-PT4e | 18 | merR | S67153_KC:i:1401974 | 5635 | 6066 | + | mercury resistance transcriptiona | plus | STRESS | METAL | MERCURY | MERCURY | BLASTX | 144 | 144 | 100 | 93,75 | 144 | CAA77320.1 | mercury resistance transcriptional regulator MerR |
| 10218_plasmid_0 | *Phytobacter ursingii* | Pu-PT4e | 18 | aac(3)-IIe | S67325_KC:i:2202298 | 3607 | 4464 | - | aminoglycoside N-acetyltransfera | core | AMR | AMR | AMINOGLYCOSIDE | GENTAMICIN | EXACTX | 286 | 286 | 100 | 100 | 286 | WP_000557452. | aminoglycoside N-acetyltransferase AAC(3)-IIe |
| 10218_plasmid_0 | *Phytobacter ursingii* | Pu-PT4e | 18 | blaTEM | S67325_KC:i:2202298 | 4609 | 5463 | - | TEM family class A beta-lactamas | core | AMR | AMR | BETA-LACTAM | BETA-LACTAM | BLASTX | 285 | 286 | 100 | 99,65 | 286 | WP_000027057. | broad-spectrum class A beta-lactamase TEM-1 |
| 10218_plasmid_1 | *Phytobacter ursingii* | Pu-PT4e | 13 | pcoS | S67211_KC:i:7098158 | 4541 | 5938 | - | copper resistance membrane spa | plus | STRESS | METAL | COPPER | COPPER | BLASTX | 466 | 466 | 100 | 98,71 | 466 | CAA58530.1 | copper resistance membrane spanning protein PcoS |
| 10218_plasmid_1 | *Phytobacter ursingii* | Pu-PT4e | 13 | pcoR | S67211_KC:i:7098158 | 5938 | 6615 | - | copper response regulator transc | plus | STRESS | METAL | COPPER | COPPER | EXACTX | 226 | 226 | 100 | 100 | 226 | CAA58529.1 | copper response regulator transcription factor PcoR |
| 10218_plasmid_1 | *Phytobacter ursingii* | Pu-PT4e | 13 | pcoD | S67211_KC:i:7098158 | 6673 | 7599 | - | copper resistance inner membran | plus | STRESS | METAL | COPPER | COPPER | EXACTX | 309 | 309 | 100 | 100 | 309 | CAA58528.1 | copper resistance inner membrane protein PcoD |
| 10218_plasmid_1 | *Phytobacter ursingii* | Pu-PT4e | 13 | pcoC | S67211_KC:i:7098158 | 7607 | 7984 | - | copper resistance system metallc | plus | STRESS | METAL | COPPER | COPPER | EXACTX | 126 | 126 | 100 | 100 | 126 | CAA58527.1 | copper resistance system metallochaperone PcoC |
| 10218_plasmid_1 | *Phytobacter ursingii* | Pu-PT4e | 13 | pcoB | S67211_KC:i:7098158 | 8027 | 8914 | - | copper-binding protein PcoB | plus | STRESS | METAL | COPPER | COPPER | BLASTX | 296 | 296 | 100 | 99,66 | 296 | CAA58526.1 | copper-binding protein PcoB |
| 10218_plasmid_1 | *Phytobacter ursingii* | Pu-PT4e | 13 | pcoA | S67211_KC:i:7098158 | 8923 | 10737 | - | multicopper oxidase PcoA | plus | STRESS | METAL | COPPER | COPPER | EXACTX | 605 | 605 | 100 | 100 | 605 | CAA58525.1 | multicopper oxidase PcoA |
| 10218_plasmid_1 | *Phytobacter ursingii* | Pu-PT4e | 13 | silP | S67211_KC:i:7098158 | 12722 | 15190 | - | Ag(+)-translocating P-type ATPas | plus | STRESS | METAL | SILVER | SILVER | BLASTX | 823 | 824 | 100 | 98,54 | 824 | AAD11750.1 | Ag(+)-translocating P-type ATPase SilP |
| 10218_plasmid_1 | *Phytobacter ursingii* | Pu-PT4e | 13 | silA | S67211_KC:i:7098158 | 15818 | 18961 | - | Cu(+)/Ag(+) efflux RND transport | plus | STRESS | METAL | COPPER/SILVER | COPPER/SILVER | BLASTX | 1048 | 1048 | 100 | 99,14 | 1048 | AAD11749.1 | Cu(+)/Ag(+) efflux RND transporter permease subunit SilA |
| 10218_plasmid_1 | *Phytobacter ursingii* | Pu-PT4e | 13 | silB | S67211_KC:i:7098158 | 18975 | 20264 | - | Cu(+)/Ag(+) efflux RND transport | plus | STRESS | METAL | COPPER/SILVER | COPPER/SILVER | BLASTX | 430 | 430 | 100 | 96,05 | 430 | AAD11748.1 | Cu(+)/Ag(+) efflux RND transporter periplasmic adaptor subunit Si |
| 10218_plasmid_1 | *Phytobacter ursingii* | Pu-PT4e | 13 | silF | S67211_KC:i:7098158 | 20381 | 20731 | - | Cu(+)/Ag(+) efflux RND transport | plus | STRESS | METAL | COPPER/SILVER | COPPER/SILVER | BLASTX | 117 | 117 | 100 | 96,58 | 117 | KGL71342.1 | Cu(+)/Ag(+) efflux RND transporter periplasmic metallochaperone |
| 10218_plasmid_1 | *Phytobacter ursingii* | Pu-PT4e | 13 | silC | S67211_KC:i:7098158 | 20764 | 22146 | - | Cu(+)/Ag(+) efflux RND transport | plus | STRESS | METAL | COPPER/SILVER | COPPER/SILVER | BLASTX | 461 | 461 | 100 | 96,96 | 461 | SPD-PT96884.1 | Cu(+)/Ag(+) efflux RND transporter outer membrane channel SilC |
| 10218_plasmid_1 | *Phytobacter ursingii* | Pu-PT4e | 13 | silR | S67211_KC:i:7098158 | 22335 | 23012 | + | copper/silver response regulator | plus | STRESS | METAL | COPPER/SILVER | COPPER/SILVER | BLASTX | 226 | 226 | 100 | 97,79 | 226 | SPD-PT96883.1 | copper/silver response regulator transcription factor SilR |
| 10218_plasmid_1 | *Phytobacter ursingii* | Pu-PT4e | 13 | silS | S67211_KC:i:7098158 | 23008 | 24462 | + | copper/silver sensor histidine kina | plus | STRESS | METAL | COPPER/SILVER | COPPER/SILVER | BLASTX | 485 | 491 | 98,78 | 98,14 | 485 | SPD-PT96882.1 | copper/silver sensor histidine kinase SilS |
| 10218_plasmid_1 | *Phytobacter ursingii* | Pu-PT4e | 13 | arsR | S67327_KC:i:4067439 | 276 | 626 | + | As(III)-sensing metalloregulatory | plus | STRESS | METAL | ARSENIC | ARSENIC | EXACTX | 117 | 117 | 100 | 100 | 117 | AAB09624.1 | As(III)-sensing metalloregulatory transcriptional repressor ArsR |
| 10218_plasmid_1 | *Phytobacter ursingii* | Pu-PT4e | 13 | arsD | S67327_KC:i:4067439 | 677 | 1036 | + | arsenite efflux transporter metallc | plus | STRESS | METAL | ARSENIC | ARSENITE | BLASTX | 120 | 120 | 100 | 98,33 | 120 | AAB09625.1 | arsenite efflux transporter metallochaperone ArsD |
| 10218_plasmid_1 | *Phytobacter ursingii* | Pu-PT4e | 13 | arsA | S67327_KC:i:4067439 | 1057 | 2805 | + | arsenite efflux transporter ATPase | plus | STRESS | METAL | ARSENIC | ARSENITE | BLASTX | 583 | 583 | 100 | 99,14 | 583 | AAB09626.1 | arsenite efflux transporter ATPase subunit ArsA |
| 10218_plasmid_1 | *Phytobacter ursingii* | Pu-PT4e | 13 | arsB | S67327_KC:i:4067439 | 2857 | 4143 | + | arsenite efflux transporter membr | plus | STRESS | METAL | ARSENIC | ARSENITE | BLASTX | 429 | 429 | 100 | 98,37 | 429 | BAA24823.1 | arsenite efflux transporter membrane subunit ArsB |
| 10218_plasmid_1 | *Phytobacter ursingii* | Pu-PT4e | 13 | arsC | S67327_KC:i:4067439 | 4159 | 4581 | + | glutaredoxin-dependent arsenate | plus | STRESS | METAL | ARSENIC | ARSENATE | BLASTX | 141 | 141 | 100 | 99,29 | 141 | AAB09628.1 | glutaredoxin-dependent arsenate reductase |
| 10280_chromosome | *Phytobacter diazotrophicus* | PD-PT1 | | pcoS | S1537_KC:i:2312520 | 993 | 2390 | - | copper resistance membrane spa | plus | STRESS | METAL | COPPER | COPPER | BLASTX | 466 | 466 | 100 | 98,71 | 466 | CAA58530.1 | copper resistance membrane spanning protein PcoS |
| 10280_chromosome | *Phytobacter diazotrophicus* | PD-PT1 | | pcoR | S1537_KC:i:2312520 | 2390 | 3067 | - | copper response regulator transc | plus | STRESS | METAL | COPPER | COPPER | BLASTX | 226 | 226 | 100 | 99,56 | 226 | CAA58529.1 | copper response regulator transcription factor PcoR |
| 10280_chromosome | *Phytobacter diazotrophicus* | PD-PT1 | | pcoD | S1537_KC:i:2312520 | 3125 | 4051 | - | copper resistance inner membran | plus | STRESS | METAL | COPPER | COPPER | BLASTX | 309 | 309 | 100 | 99,68 | 309 | CAA58528.1 | copper resistance inner membrane protein PcoD |
| 10280_chromosome | *Phytobacter diazotrophicus* | PD-PT1 | | pcoC | S1537_KC:i:2312520 | 4059 | 4436 | - | copper resistance system metallc | plus | STRESS | METAL | COPPER | COPPER | EXACTX | 126 | 126 | 100 | 100 | 126 | CAA58527.1 | copper resistance system metallochaperone PcoC |
| 10280_chromosome | *Phytobacter diazotrophicus* | PD-PT1 | | pcoB | S1537_KC:i:2312520 | 4479 | 5366 | - | copper-binding protein PcoB | plus | STRESS | METAL | COPPER | COPPER | EXACTX | 296 | 296 | 100 | 100 | 296 | CAA58526.1 | copper-binding protein PcoB |
| 10280_chromosome | *Phytobacter diazotrophicus* | PD-PT1 | | pcoA | S1537_KC:i:2312520 | 5375 | 7189 | - | multicopper oxidase PcoA | plus | STRESS | METAL | COPPER | COPPER | EXACTX | 605 | 605 | 100 | 100 | 605 | CAA58525.1 | multicopper oxidase PcoA |
| 10280_chromosome | *Phytobacter diazotrophicus* | PD-PT1 | | silP | S1537_KC:i:2312520 | 9174 | 11642 | - | Ag(+)-translocating P-type ATPas | plus | STRESS | METAL | SILVER | SILVER | BLASTX | 823 | 824 | 100 | 98,3 | 824 | AAD11750.1 | Ag(+)-translocating P-type ATPase SilP |
| 10280_chromosome | *Phytobacter diazotrophicus* | PD-PT1 | | silA | S1537_KC:i:2312520 | 12270 | 15413 | - | Cu(+)/Ag(+) efflux RND transport | plus | STRESS | METAL | COPPER/SILVER | COPPER/SILVER | BLASTX | 1048 | 1048 | 100 | 99,33 | 1048 | AAD11749.1 | Cu(+)/Ag(+) efflux RND transporter permease subunit SilA |
| 10280_chromosome | *Phytobacter diazotrophicus* | PD-PT1 | | silB | S1537_KC:i:2312520 | 15427 | 16716 | - | Cu(+)/Ag(+) efflux RND transport | plus | STRESS | METAL | COPPER/SILVER | COPPER/SILVER | BLASTX | 430 | 430 | 100 | 96,28 | 430 | AAD11748.1 | Cu(+)/Ag(+) efflux RND transporter periplasmic adaptor subunit Si |
| 10280_chromosome | *Phytobacter diazotrophicus* | PD-PT1 | | silF | S1537_KC:i:2312520 | 16833 | 17183 | - | Cu(+)/Ag(+) efflux RND transport | plus | STRESS | METAL | COPPER/SILVER | COPPER/SILVER | BLASTX | 117 | 117 | 100 | 96,58 | 117 | KGL71342.1 | Cu(+)/Ag(+) efflux RND transporter periplasmic metallochaperone |
| 10280_chromosome | *Phytobacter diazotrophicus* | PD-PT1 | | silC | S1537_KC:i:2312520 | 17216 | 18598 | - | Cu(+)/Ag(+) efflux RND transport | plus | STRESS | METAL | COPPER/SILVER | COPPER/SILVER | BLASTX | 461 | 461 | 100 | 96,96 | 461 | SPD-PT96884.1 | Cu(+)/Ag(+) efflux RND transporter outer membrane channel SilC |
| 10280_chromosome | *Phytobacter diazotrophicus* | PD-PT1 | | silR | S1537_KC:i:2312520 | 18788 | 19465 | + | copper/silver response regulator | plus | STRESS | METAL | COPPER/SILVER | COPPER/SILVER | BLASTX | 226 | 226 | 100 | 97,79 | 226 | SPD-PT96883.1 | copper/silver response regulator transcription factor SilR |
| 10280_chromosome | *Phytobacter diazotrophicus* | PD-PT1 | | silS | S1537_KC:i:2312520 | 19461 | 20930 | + | copper/silver sensor histidine kina | plus | STRESS | METAL | COPPER/SILVER | COPPER/SILVER | BLASTX | 490 | 491 | 99,8 | 98,78 | 490 | SPD-PT96882.1 | copper/silver sensor histidine kinase SilS |
| 10280_chromosome | *Phytobacter diazotrophicus* | PD-PT1 | | oqxB | S162292_KC:i:1005457 | 3691 | 6840 | - | multidrug efflux RND transporter | core | AMR | AMR | PHENICOL/QUINOLO | PHENICOL/QUINOL | BLASTX | 1050 | 1050 | 100 | 97,05 | 1050 | WP_004174783. | multidrug efflux RND transporter permease subunit OqxB5 |
| 10280_chromosome | *Phytobacter diazotrophicus* | PD-PT1 | | oqxA | S162292_KC:i:1005457 | 6867 | 8039 | - | multidrug efflux RND transporter | core | AMR | AMR | PHENICOL/QUINOLO | PHENICOL/QUINOL | BLASTX | 391 | 391 | 100 | 90,54 | 391 | WP_002914189. | multidrug efflux RND transporter periplasmic adaptor subunit OqxA |
| 10280_chromosome | *Phytobacter diazotrophicus* | PD-PT1 | | arsC | S163314_KC:i:5315463 | 36873 | 37295 | - | glutaredoxin-dependent arsenate | plus | STRESS | METAL | ARSENIC | ARSENATE | BLASTX | 141 | 141 | 100 | 92,2 | 141 | BAA24824.1 | glutaredoxin-dependent arsenate reductase |
| 10280_chromosome | *Phytobacter diazotrophicus* | PD-PT1 | | fieF | S3691_KC:i:16443513 | 63674 | 64549 | - | CDF family cation-efflux transpor | plus | STRESS | METAL | NA | NA | BLASTX | 292 | 300 | 97,33 | 88,36 | 292 | BAE77395.1 | CDF family cation-efflux transporter FieF |
| 10280_plasmid_2 | *Phytobacter diazotrophicus* | PD-PT1 | 1 | blaSHV-12 | S161620_KC:i:673848 | 3607 | 4464 | - | extended-spectrum class A beta-l | core | AMR | AMR | BETA-LACTAM | CEFIDEROCOL/CEF | ALLELEX | 286 | 286 | 100 | 100 | 286 | WP_002904004. | extended-spectrum class A beta-lactamase SHV-12 |
| 10280_plasmid_2 | *Phytobacter diazotrophicus* | PD-PT1 | 1 | ere(A) | S162520_KC:i:1382673 | 334 | 1371 | - | EreA family erythromycin esteras | core | AMR | AMR | MACROLIDE | ERYTHROMYCIN | PARTIALX | 346 | 408 | 84,8 | 100 | 346 | WP_021566672. | EreA family erythromycin esterase |
| 10280_plasmid_2 | *Phytobacter diazotrophicus* | PD-PT1 | 1 | arr | S162520_KC:i:1382673 | 2255 | 2665 | - | NAD(+)--rifampin ADP-ribosyltran | core | AMR | AMR | RIFAMYCIN | RIFAMYCIN | EXACTX | 137 | 137 | 100 | 100 | 137 | WP_012695486. | NAD(+)--rifampin ADP-ribosyltransferase |
| 10280_plasmid_2 | *Phytobacter diazotrophicus* | PD-PT1 | 1 | aac(3)-IIg | S162520_KC:i:1382673 | 2796 | 3602 | - | aminoglycoside N-acetyltransfera | core | AMR | AMR | AMINOGLYCOSIDE | GENTAMICIN | EXACTX | 269 | 269 | 100 | 100 | 269 | WP_012695485. | aminoglycoside N-acetyltransferase AAC(3)-IIg |
| 10280_plasmid_2 | *Phytobacter diazotrophicus* | PD-PT1 | 1 | aac(6')-IIc | S162520_KC:i:1382673 | 5690 | 6268 | - | aminoglycoside N-acetyltransfera | core | AMR | AMR | AMINOGLYCOSIDE | GENTAMICIN/KANA | EXACTX | 193 | 193 | 100 | 100 | 193 | WP_012695484. | aminoglycoside N-acetyltransferase AAC(6')-IIc |
| 10280_plasmid_2 | *Phytobacter diazotrophicus* | PD-PT1 | 1 | blaDHA-7 | S2297_KC:i:3199683 | 1384 | 2520 | + | extended-spectrum class C beta- | core | AMR | AMR | BETA-LACTAM | CEPHALOSPORIN | ALLELEX | 379 | 379 | 100 | 100 | 379 | WP_058648119. | extended-spectrum class C beta-lactamase DHA-7 |
| 10280_plasmid_2 | *Phytobacter diazotrophicus* | PD-PT1 | 1 | qnrB4 | S2297_KC:i:3199683 | 6647 | 7288 | + | quinolone resistance pentapeptid | core | AMR | AMR | QUINOLONE | QUINOLONE | ALLELEX | 214 | 214 | 100 | 100 | 214 | WP_017900990. | quinolone resistance pentapeptide repeat protein QnrB4 |
| 10280_plasmid_2 | *Phytobacter diazotrophicus* | PD-PT1 | 1 | qacE | S3261_KC:i:346212 | 2 | 274 | + | quaternary ammonium compounc | core | STRESS | BIOCIDE | QUATERNARY AMM | QUATERNARY AMM | PARTIAL_CO | 91 | 115 | 79,13 | 100 | 91 | WP_000679427. | quaternary ammonium compound efflux SMR transporter QacE de |
| 10280_plasmid_2 | *Phytobacter diazotrophicus* | PD-PT1 | 1 | sul1 | S3261_KC:i:346212 | 271 | 1107 | + | sulfonamide-resistant dihydropter | core | AMR | AMR | SULFONAMIDE | SULFONAMIDE | EXACTX | 279 | 279 | 100 | 100 | 279 | WP_000259031. | sulfonamide-resistant dihydropteroate synthase Sul1 |
| 10280_plasmid_2 | *Phytobacter diazotrophicus* | PD-PT1 | 1 | merE | S3765_KC:i:4533275 | 4388 | 4621 | - | broad-spectrum mercury transpor | plus | STRESS | METAL | MERCURY | MERCURY | BLASTX | 78 | 78 | 100 | 96,15 | 78 | AAC38236.1 | broad-spectrum mercury transporter MerE |
| 10280_plasmid_2 | *Phytobacter diazotrophicus* | PD-PT1 | 1 | merD | S3765_KC:i:4533275 | 4621 | 4983 | - | mercury resistance co-regulator M | plus | STRESS | METAL | MERCURY | MERCURY | BLASTX | 121 | 121 | 100 | 90,08 | 121 | AAC38221.1 | mercury resistance co-regulator MerD |
| 10280_plasmid_2 | *Phytobacter diazotrophicus* | PD-PT1 | 1 | merA | S3765_KC:i:4533275 | 5004 | 6686 | - | mercury(II) reductase | plus | STRESS | METAL | MERCURY | MERCURY | BLASTX | 561 | 561 | 100 | 93,05 | 561 | ACU65296.1 | mercury(II) reductase |
| 10280_plasmid_2 | *Phytobacter diazotrophicus* | PD-PT1 | 1 | merT | S3765_KC:i:4533275 | 7472 | 7816 | - | mercuric transport protein MerT | plus | STRESS | METAL | MERCURY | MERCURY | BLASTX | 115 | 116 | 99,14 | 99,13 | 115 | CAA70196.1 | mercuric transport protein MerT |
| 10280_plasmid_2 | *Phytobacter diazotrophicus* | PD-PT1 | 1 | merR | S3765_KC:i:4533275 | 7906 | 8331 | + | mercury resistance transcriptiona | plus | STRESS | METAL | MERCURY | MERCURY | BLASTX | 142 | 144 | 98,61 | 92,96 | 142 | CAA77320.1 | mercury resistance transcriptional regulator MerR |
| 10280_plasmid_2 | *Phytobacter diazotrophicus* | PD-PT1 | 1 | blaTEM-1 | S3765_KC:i:4533275 | 14930 | 15787 | - | broad-spectrum class A beta-lacta | core | AMR | AMR | BETA-LACTAM | BETA-LACTAM | ALLELEX | 286 | 286 | 100 | 100 | 286 | WP_000027057. | broad-spectrum class A beta-lactamase TEM-1 |
| 10282_chromosome | *Phytobacter diazotrophicus* | PD-PT1 | | arsC | S33052_KC:i:6110118 | 41372 | 41794 | + | glutaredoxin-dependent arsenate | plus | STRESS | METAL | ARSENIC | ARSENATE | BLASTX | 141 | 141 | 100 | 92,2 | 141 | BAA24824.1 | glutaredoxin-dependent arsenate reductase |
| 10282_chromosome | *Phytobacter diazotrophicus* | PD-PT1 | | silS | S33358_KC:i:1710017 | 5103 | 6572 | - | copper/silver sensor histidine kina | plus | STRESS | METAL | COPPER/SILVER | COPPER/SILVER | BLASTX | 490 | 491 | 99,8 | 98,78 | 490 | SPD-PT96882.1 | copper/silver sensor histidine kinase SilS |
| 10282_chromosome | *Phytobacter diazotrophicus* | PD-PT1 | | silR | S33358_KC:i:1710017 | 6568 | 7245 | - | copper/silver response regulator | plus | STRESS | METAL | COPPER/SILVER | COPPER/SILVER | BLASTX | 226 | 226 | 100 | 97,79 | 226 | SPD-PT96883.1 | copper/silver response regulator transcription factor SilR |
| 10282_chromosome | *Phytobacter diazotrophicus* | PD-PT1 | | silC | S33358_KC:i:1710017 | 7435 | 8817 | + | Cu(+)/Ag(+) efflux RND transport | plus | STRESS | METAL | COPPER/SILVER | COPPER/SILVER | BLASTX | 461 | 461 | 100 | 96,96 | 461 | SPD-PT96884.1 | Cu(+)/Ag(+) efflux RND transporter outer membrane channel SilC |
| 10282_chromosome | *Phytobacter diazotrophicus* | PD-PT1 | | silF | S33358_KC:i:1710017 | 8850 | 9200 | + | Cu(+)/Ag(+) efflux RND transport | plus | STRESS | METAL | COPPER/SILVER | COPPER/SILVER | BLASTX | 117 | 117 | 100 | 96,58 | 117 | KGL71342.1 | Cu(+)/Ag(+) efflux RND transporter periplasmic metallochaperone |
| 10282_chromosome | *Phytobacter diazotrophicus* | PD-PT1 | | silB | S33358_KC:i:1710017 | 9317 | 10606 | + | Cu(+)/Ag(+) efflux RND transport | plus | STRESS | METAL | COPPER/SILVER | COPPER/SILVER | BLASTX | 430 | 430 | 100 | 96,28 | 430 | AAD11748.1 | Cu(+)/Ag(+) efflux RND transporter periplasmic adaptor subunit Si |
| 10282_chromosome | *Phytobacter diazotrophicus* | PD-PT1 | | silA | S33358_KC:i:1710017 | 10620 | 13763 | + | Cu(+)/Ag(+) efflux RND transport | plus | STRESS | METAL | COPPER/SILVER | COPPER/SILVER | BLASTX | 1048 | 1048 | 100 | 99,33 | 1048 | AAD11749.1 | Cu(+)/Ag(+) efflux RND transporter permease subunit SilA |
| 10282_chromosome | *Phytobacter diazotrophicus* | PD-PT1 | | silP | S33358_KC:i:1710017 | 14391 | 16859 | + | Ag(+)-translocating P-type ATPas | plus | STRESS | METAL | SILVER | SILVER | BLASTX | 823 | 824 | 100 | 98,3 | 824 | AAD11750.1 | Ag(+)-translocating P-type ATPase SilP |
| 10282_chromosome | *Phytobacter diazotrophicus* | PD-PT1 | | pcoA | S33358_KC:i:1710017 | 18844 | 20658 | + | multicopper oxidase PcoA | plus | STRESS | METAL | COPPER | COPPER | EXACTX | 605 | 605 | 100 | 100 | 605 | CAA58525.1 | multicopper oxidase PcoA |
| 10282_chromosome | *Phytobacter diazotrophicus* | PD-PT1 | | pcoB | S33358_KC:i:1710017 | 20667 | 21554 | + | copper-binding protein PcoB | plus | STRESS | METAL | COPPER | COPPER | EXACTX | 296 | 296 | 100 | 100 | 296 | CAA58526.1 | copper-binding protein PcoB |
| 10282_chromosome | *Phytobacter diazotrophicus* | PD-PT1 | | pcoC | S33358_KC:i:1710017 | 21597 | 21974 | + | copper resistance system metallc | plus | STRESS | METAL | COPPER | COPPER | EXACTX | 126 | 126 | 100 | 100 | 126 | CAA58527.1 | copper resistance system metallochaperone PcoC |
| 10282_chromosome | *Phytobacter diazotrophicus* | PD-PT1 | | pcoD | S33358_KC:i:1710017 | 21982 | 22908 | + | copper resistance inner membran | plus | STRESS | METAL | COPPER | COPPER | BLASTX | 309 | 309 | 100 | 99,68 | 309 | CAA58528.1 | copper resistance inner membrane protein PcoD |
| 10282_chromosome | *Phytobacter diazotrophicus* | PD-PT1 | | pcoR | S33358_KC:i:1710017 | 22966 | 23643 | + | copper response regulator transc | plus | STRESS | METAL | COPPER | COPPER | BLASTX | 226 | 226 | 100 | 99,56 | 226 | CAA58529.1 | copper response regulator transcription factor PcoR |
| 10282_chromosome | *Phytobacter diazotrophicus* | PD-PT1 | | pcoS | S33358_KC:i:1710017 | 23643 | 25040 | + | copper resistance membrane spa | plus | STRESS | METAL | COPPER | COPPER | BLASTX | 466 | 466 | 100 | 98,71 | 466 | CAA58530.1 | copper resistance membrane spanning protein PcoS |
| 10282_chromosome | *Phytobacter diazotrophicus* | PD-PT1 | | oqxB | S33594_KC:i:1172143 | 3691 | 6840 | - | multidrug efflux RND transporter | core | AMR | AMR | PHENICOL/QUINOLO | PHENICOL/QUINOL | BLASTX | 1050 | 1050 | 100 | 97,05 | 1050 | WP_004174783. | multidrug efflux RND transporter permease subunit OqxB5 |
| 10282_chromosome | *Phytobacter diazotrophicus* | PD-PT1 | | oqxA | S33594_KC:i:1172143 | 6867 | 8039 | - | multidrug efflux RND transporter | core | AMR | AMR | PHENICOL/QUINOLO | PHENICOL/QUINOL | BLASTX | 391 | 391 | 100 | 90,54 | 391 | WP_002914189. | multidrug efflux RND transporter periplasmic adaptor subunit OqxA |
| 10282_chromosome | *Phytobacter diazotrophicus* | PD-PT1 | | fieF | S36126_KC:i:11256416 | 63674 | 64549 | - | CDF family cation-efflux transpor | plus | STRESS | METAL | NA | NA | BLASTX | 292 | 300 | 97,33 | 88,36 | 292 | BAE77395.1 | CDF family cation-efflux transporter FieF |
| 10282_plasmid_0 | *Phytobacter diazotrophicus* | PD-PT1 | 1 | merE | S33276_KC:i:3971207 | 4388 | 4621 | - | broad-spectrum mercury transpor | plus | STRESS | METAL | MERCURY | MERCURY | BLASTX | 78 | 78 | 100 | 96,15 | 78 | AAC38236.1 | broad-spectrum mercury transporter MerE |
| 10282_plasmid_0 | *Phytobacter diazotrophicus* | PD-PT1 | 1 | merD | S33276_KC:i:3971207 | 4621 | 4983 | - | mercury resistance co-regulator M | plus | STRESS | METAL | MERCURY | MERCURY | BLASTX | 121 | 121 | 100 | 90,08 | 121 | AAC38221.1 | mercury resistance co-regulator MerD |
| 10282_plasmid_0 | *Phytobacter diazotrophicus* | PD-PT1 | 1 | merA | S33276_KC:i:3971207 | 5004 | 6686 | - | mercury(II) reductase | plus | STRESS | METAL | MERCURY | MERCURY | BLASTX | 561 | 561 | 100 | 93,05 | 561 | ACU65296.1 | mercury(II) reductase |
| 10282_plasmid_0 | *Phytobacter diazotrophicus* | PD-PT1 | 1 | merT | S33276_KC:i:3971207 | 7472 | 7816 | - | mercuric transport protein MerT | plus | STRESS | METAL | MERCURY | MERCURY | BLASTX | 115 | 116 | 99,14 | 99,13 | 115 | CAA70196.1 | mercuric transport protein MerT |
| 10282_plasmid_0 | *Phytobacter diazotrophicus* | PD-PT1 | 1 | merR | S33276_KC:i:3971207 | 7906 | 8331 | + | mercury resistance transcriptiona | plus | STRESS | METAL | MERCURY | MERCURY | BLASTX | 142 | 144 | 98,61 | 92,96 | 142 | CAA77320.1 | mercury resistance transcriptional regulator MerR |
| 10282_plasmid_0 | *Phytobacter diazotrophicus* | PD-PT1 | 1 | blaTEM-1 | S33276_KC:i:3971207 | 14930 | 15787 | - | broad-spectrum class A beta-lacta | core | AMR | AMR | BETA-LACTAM | BETA-LACTAM | ALLELEX | 286 | 286 | 100 | 100 | 286 | WP_000027057. | broad-spectrum class A beta-lactamase TEM-1 |

| | | | | | | | | | | | | | | | | | | | | | | |
|---|---|---|---|---|---|---|---|---|---|---|---|---|---|---|---|---|---|---|---|---|---|---|
| 10282_plasmid_0 | *Phytobacter diazotrophicus* | PD-PT1 | 1 | blaSHV-12 | S493854_KC:i:684221 | 3607 | 4464 | - | extended-spectrum class A beta-l | core | AMR | AMR | BETA-LACTAM | CEFIDEROCOL/CEF | ALLELEX | 286 | 286 | 100 | 100 | 286 | WP_002904004. | extended-spectrum class A beta-lactamase SHV-12 |
| 10282_plasmid_0 | *Phytobacter diazotrophicus* | PD-PT1 | 1 | sul1 | S504766_KC:i:1550050 | 719 | 1555 | - | sulfonamide-resistant dihydropter | core | AMR | AMR | SULFONAMIDE | SULFONAMIDE | EXACTX | 279 | 279 | 100 | 100 | 279 | WP_000259031. | sulfonamide-resistant dihydropteroate synthase Sul1 |
| 10282_plasmid_0 | *Phytobacter diazotrophicus* | PD-PT1 | 1 | qacEdelta1 | S504766_KC:i:1550050 | 1552 | 1896 | - | quaternary ammonium compound | core | STRESS | BIOCIDE | QUATERNARY AMM | QUATERNARY AMM | ALLELEX | 115 | 115 | 100 | 100 | 115 | WP_000679427. | quaternary ammonium compound efflux SMR transporter QacE de |
| 10282_plasmid_0 | *Phytobacter diazotrophicus* | PD-PT1 | 1 | ere(A) | S504766_KC:i:1550050 | 2082 | 3119 | - | EreA family erythromycin esteras | core | AMR | AMR | MACROLIDE | ERYTHROMYCIN | PARTIALX | 346 | 408 | 84,8 | 100 | 346 | WP_021566672. | EreA family erythromycin esterase |
| 10282_plasmid_0 | *Phytobacter diazotrophicus* | PD-PT1 | 1 | arr | S504766_KC:i:1550050 | 4003 | 4413 | - | NAD(+)--rifampin ADP-ribosyltran | core | AMR | AMR | RIFAMYCIN | RIFAMYCIN | EXACTX | 137 | 137 | 100 | 100 | 137 | WP_012695486. | NAD(+)--rifampin ADP-ribosyltransferase |
| 10282_plasmid_0 | *Phytobacter diazotrophicus* | PD-PT1 | 1 | aac(3)-IIg | S504766_KC:i:1550050 | 4544 | 5350 | - | aminoglycoside N-acetyltransfera | core | AMR | AMR | AMINOGLYCOSIDE | GENTAMICIN | EXACTX | 269 | 269 | 100 | 100 | 269 | WP_012695485. | aminoglycoside N-acetyltransferase AAC(3)-IIg |
| 10282_plasmid_0 | *Phytobacter diazotrophicus* | PD-PT1 | 1 | aac(6')-IIc | S504766_KC:i:1550050 | 7438 | 8016 | - | aminoglycoside N-acetyltransfera | core | AMR | AMR | AMINOGLYCOSIDE | GENTAMICIN/KANA | EXACTX | 193 | 193 | 100 | 100 | 193 | WP_012695484. | aminoglycoside N-acetyltransferase AAC(6')-IIc |
| 10295_chromosome | *Phytobacter diazotrophicus* | PD-PT1 | | pcoS | S154751_KC:i:2064630 | 993 | 2390 | - | copper resistance membrane spa | plus | STRESS | METAL | COPPER | COPPER | BLASTX | 466 | 466 | 100 | 98,71 | 466 | CAA58530.1 | copper resistance membrane spanning protein PcoS |
| 10295_chromosome | *Phytobacter diazotrophicus* | PD-PT1 | | pcoR | S154751_KC:i:2064630 | 2390 | 3067 | - | copper response regulator transc | plus | STRESS | METAL | COPPER | COPPER | BLASTX | 226 | 226 | 100 | 99,56 | 226 | CAA58529.1 | copper response regulator transcription factor PcoR |
| 10295_chromosome | *Phytobacter diazotrophicus* | PD-PT1 | | pcoD | S154751_KC:i:2064630 | 3125 | 4051 | - | copper resistance inner membran | plus | STRESS | METAL | COPPER | COPPER | BLASTX | 309 | 309 | 100 | 99,68 | 309 | CAA58528.1 | copper resistance inner membrane protein PcoD |
| 10295_chromosome | *Phytobacter diazotrophicus* | PD-PT1 | | pcoC | S154751_KC:i:2064630 | 4059 | 4436 | - | copper resistance system metallo | plus | STRESS | METAL | COPPER | COPPER | EXACTX | 126 | 126 | 100 | 100 | 126 | CAA58527.1 | copper resistance system metallochaperone PcoC |
| 10295_chromosome | *Phytobacter diazotrophicus* | PD-PT1 | | pcoB | S154751_KC:i:2064630 | 4479 | 5366 | - | copper-binding protein PcoB | plus | STRESS | METAL | COPPER | COPPER | EXACTX | 296 | 296 | 100 | 100 | 296 | CAA58526.1 | copper-binding protein PcoB |
| 10295_chromosome | *Phytobacter diazotrophicus* | PD-PT1 | | pcoA | S154751_KC:i:2064630 | 5375 | 7189 | - | multicopper oxidase PcoA | plus | STRESS | METAL | COPPER | COPPER | EXACTX | 605 | 605 | 100 | 100 | 605 | CAA58525.1 | multicopper oxidase PcoA |
| 10295_chromosome | *Phytobacter diazotrophicus* | PD-PT1 | | silP | S154751_KC:i:2064630 | 9174 | 11642 | - | Ag(+)-translocating P-type ATPas | plus | STRESS | METAL | SILVER | SILVER | BLASTX | 823 | 824 | 100 | 98,3 | 824 | AAD11750.1 | Ag(+)-translocating P-type ATPase SilP |
| 10295_chromosome | *Phytobacter diazotrophicus* | PD-PT1 | | silA | S154751_KC:i:2064630 | 12270 | 15413 | - | Cu(+)/Ag(+) efflux RND transport | plus | STRESS | METAL | COPPER/SILVER | COPPER/SILVER | BLASTX | 1048 | 1048 | 100 | 99,33 | 1048 | AAD11749.1 | Cu(+)/Ag(+) efflux RND transporter permease subunit SilA |
| 10295_chromosome | *Phytobacter diazotrophicus* | PD-PT1 | | silB | S154751_KC:i:2064630 | 15427 | 16716 | - | Cu(+)/Ag(+) efflux RND transport | plus | STRESS | METAL | COPPER/SILVER | COPPER/SILVER | BLASTX | 430 | 430 | 100 | 96,28 | 430 | AAD11748.1 | Cu(+)/Ag(+) efflux RND transporter periplasmic adaptor subunit Si |
| 10295_chromosome | *Phytobacter diazotrophicus* | PD-PT1 | | silF | S154751_KC:i:2064630 | 16833 | 17183 | - | Cu(+)/Ag(+) efflux RND transport | plus | STRESS | METAL | COPPER/SILVER | COPPER/SILVER | BLASTX | 117 | 117 | 100 | 96,58 | 117 | KGL71342.1 | Cu(+)/Ag(+) efflux RND transporter periplasmic metallochaperone |
| 10295_chromosome | *Phytobacter diazotrophicus* | PD-PT1 | | silC | S154751_KC:i:2064630 | 17216 | 18598 | - | Cu(+)/Ag(+) efflux RND transport | plus | STRESS | METAL | COPPER/SILVER | COPPER/SILVER | BLASTX | 461 | 461 | 100 | 96,96 | 461 | SPD-PT96884.1 | Cu(+)/Ag(+) efflux RND transporter outer membrane channel SilC |
| 10295_chromosome | *Phytobacter diazotrophicus* | PD-PT1 | | silR | S154751_KC:i:2064630 | 18788 | 19465 | + | copper/silver response regulator | plus | STRESS | METAL | COPPER/SILVER | COPPER/SILVER | BLASTX | 226 | 226 | 100 | 97,79 | 226 | SPD-PT96883.1 | copper/silver response regulator transcription factor SilR |
| 10295_chromosome | *Phytobacter diazotrophicus* | PD-PT1 | | silS | S154751_KC:i:2064630 | 19461 | 20930 | + | copper/silver sensor histidine kina | plus | STRESS | METAL | COPPER/SILVER | COPPER/SILVER | BLASTX | 490 | 491 | 99,8 | 98,78 | 490 | SPD-PT96882.1 | copper/silver sensor histidine kinase SilS |
| 10295_chromosome | *Phytobacter diazotrophicus* | PD-PT1 | | arsC | S156109_KC:i:5514923 | 36873 | 37295 | - | glutaredoxin-dependent arsenate | plus | STRESS | METAL | ARSENIC | ARSENATE | BLASTX | 141 | 141 | 100 | 92,2 | 141 | BAA24824.1 | glutaredoxin-dependent arsenate reductase |
| 10295_chromosome | *Phytobacter diazotrophicus* | PD-PT1 | | oqxB | S5276_KC:i:1054273 | 3691 | 6840 | - | multidrug efflux RND transporter | core | AMR | AMR | PHENICOL/QUINOLO | PHENICOL/QUINOL | BLASTX | 1050 | 1050 | 100 | 97,05 | 1050 | WP_004174783. | multidrug efflux RND transporter permease subunit OqxB5 |
| 10295_chromosome | *Phytobacter diazotrophicus* | PD-PT1 | | oqxA | S5276_KC:i:1054273 | 6867 | 8039 | - | multidrug efflux RND transporter | core | AMR | AMR | PHENICOL/QUINOLO | PHENICOL/QUINOL | BLASTX | 391 | 391 | 100 | 90,54 | 391 | WP_002914189. | multidrug efflux RND transporter periplasmic adaptor subunit Oqx |
| 10295_chromosome | *Phytobacter diazotrophicus* | PD-PT1 | | fieF | S5940_KC:i:13793616 | 63674 | 64549 | - | CDF family cation-efflux transpor | plus | STRESS | METAL | NA | NA | BLASTX | 292 | 300 | 97,33 | 88,36 | 292 | BAE77395.1 | CDF family cation-efflux transporter FieF |
| 10295_plasmid_0 | *Phytobacter diazotrophicus* | PD-PT1 | 1 | blaSHV-12 | S153036_KC:i:537422 | 3607 | 4464 | - | extended-spectrum class A beta-l | core | AMR | AMR | BETA-LACTAM | CEFIDEROCOL/CEF | ALLELEX | 286 | 286 | 100 | 100 | 286 | WP_002904004. | extended-spectrum class A beta-lactamase SHV-12 |
| 10295_plasmid_0 | *Phytobacter diazotrophicus* | PD-PT1 | 1 | sul1 | S153302_KC:i:1304177 | 719 | 1555 | - | sulfonamide-resistant dihydropter | core | AMR | AMR | SULFONAMIDE | SULFONAMIDE | EXACTX | 279 | 279 | 100 | 100 | 279 | WP_000259031. | sulfonamide-resistant dihydropteroate synthase Sul1 |
| 10295_plasmid_0 | *Phytobacter diazotrophicus* | PD-PT1 | 1 | qacEdelta1 | S153302_KC:i:1304177 | 1552 | 1896 | - | quaternary ammonium compound | core | STRESS | BIOCIDE | QUATERNARY AMM | QUATERNARY AMM | ALLELEX | 115 | 115 | 100 | 100 | 115 | WP_000679427. | quaternary ammonium compound efflux SMR transporter QacE de |
| 10295_plasmid_0 | *Phytobacter diazotrophicus* | PD-PT1 | 1 | ere(A) | S153302_KC:i:1304177 | 2082 | 3119 | - | EreA family erythromycin esteras | core | AMR | AMR | MACROLIDE | ERYTHROMYCIN | PARTIALX | 346 | 408 | 84,8 | 100 | 346 | WP_021566672. | EreA family erythromycin esterase |
| 10295_plasmid_0 | *Phytobacter diazotrophicus* | PD-PT1 | 1 | arr | S153302_KC:i:1304177 | 4003 | 4413 | - | NAD(+)--rifampin ADP-ribosyltran | core | AMR | AMR | RIFAMYCIN | RIFAMYCIN | EXACTX | 137 | 137 | 100 | 100 | 137 | WP_012695486. | NAD(+)--rifampin ADP-ribosyltransferase |
| 10295_plasmid_0 | *Phytobacter diazotrophicus* | PD-PT1 | 1 | aac(3)-IIg | S153302_KC:i:1304177 | 4544 | 5350 | - | aminoglycoside N-acetyltransfera | core | AMR | AMR | AMINOGLYCOSIDE | GENTAMICIN | EXACTX | 269 | 269 | 100 | 100 | 269 | WP_012695485. | aminoglycoside N-acetyltransferase AAC(3)-IIg |
| 10295_plasmid_0 | *Phytobacter diazotrophicus* | PD-PT1 | 1 | aac(6')-IIc | S153302_KC:i:1304177 | 7438 | 8016 | - | aminoglycoside N-acetyltransfera | core | AMR | AMR | AMINOGLYCOSIDE | GENTAMICIN/KANA | EXACTX | 193 | 193 | 100 | 100 | 193 | WP_012695484. | aminoglycoside N-acetyltransferase AAC(6')-IIc |
| 10295_plasmid_0 | *Phytobacter diazotrophicus* | PD-PT1 | 1 | merE | S155543_KC:i:3150157 | 4388 | 4621 | - | broad-spectrum mercury transpor | plus | STRESS | METAL | MERCURY | MERCURY | BLASTX | 78 | 78 | 100 | 96,15 | 78 | AAC38236.1 | broad-spectrum mercury transporter MerE |
| 10295_plasmid_0 | *Phytobacter diazotrophicus* | PD-PT1 | 1 | merD | S155543_KC:i:3150157 | 4621 | 4983 | - | mercury resistance co-regulator M | plus | STRESS | METAL | MERCURY | MERCURY | BLASTX | 121 | 121 | 100 | 90,08 | 121 | AAC38221.1 | mercury resistance co-regulator MerD |
| 10295_plasmid_0 | *Phytobacter diazotrophicus* | PD-PT1 | 1 | merA | S155543_KC:i:3150157 | 5004 | 6686 | - | mercury(II) reductase | plus | STRESS | METAL | MERCURY | MERCURY | BLASTX | 561 | 561 | 100 | 93,05 | 561 | ACU65296.1 | mercury(II) reductase |
| 10295_plasmid_0 | *Phytobacter diazotrophicus* | PD-PT1 | 1 | merT | S155543_KC:i:3150157 | 7472 | 7816 | - | mercuric transport protein MerT | plus | STRESS | METAL | MERCURY | MERCURY | BLASTX | 115 | 116 | 99,14 | 99,13 | 115 | CAA70196.1 | mercuric transport protein MerT |
| 10295_plasmid_0 | *Phytobacter diazotrophicus* | PD-PT1 | 1 | merR | S155543_KC:i:3150157 | 7906 | 8331 | + | mercury resistance transcriptiona | plus | STRESS | METAL | MERCURY | MERCURY | BLASTX | 142 | 144 | 98,61 | 92,96 | 142 | CAA77320.1 | mercury resistance transcriptional regulator MerR |
| 10295_plasmid_0 | *Phytobacter diazotrophicus* | PD-PT1 | 1 | blaTEM-1 | S155543_KC:i:3150157 | 14930 | 15787 | - | broad-spectrum class A beta-lacta | core | AMR | AMR | BETA-LACTAM | BETA-LACTAM | ALLELEX | 286 | 286 | 100 | 100 | 286 | WP_000027057. | broad-spectrum class A beta-lactamase TEM-1 |
| 10426_chromosome | *Phytobacter ursingii* | Pu-PT4e | | clpK | contig_2 | 1590210 | 1592996 | - | heat shock survival AAA family AT | plus | STRESS | HEAT | NA | NA | BLASTX | 929 | 949 | 97,89 | 99,25 | 929 | ASF80763.1 | heat shock survival AAA family ATPase ClpK |
| 10426_chromosome | *Phytobacter ursingii* | Pu-PT4e | | hsp20 | contig_2 | 1593105 | 1593671 | - | small heat shock protein sHSP20 | plus | STRESS | HEAT | NA | NA | EXACTX | 189 | 189 | 100 | 100 | 189 | CDY80020.1 | small heat shock protein sHSP20 |
| 10426_chromosome | *Phytobacter ursingii* | Pu-PT4e | | arsR | contig_2 | 2764599 | 2764949 | + | As(III)-sensing metalloregulatory | plus | STRESS | METAL | ARSENIC | ARSENIC | EXACTX | 117 | 117 | 100 | 100 | 117 | AAB09624.1 | As(III)-sensing metalloregulatory transcriptional repressor ArsR |
| 10426_chromosome | *Phytobacter ursingii* | Pu-PT4e | | arsD | contig_2 | 2765000 | 2765359 | + | arsenite efflux transporter metallo | plus | STRESS | METAL | ARSENIC | ARSENITE | BLASTX | 120 | 120 | 100 | 98,33 | 120 | AAB09625.1 | arsenite efflux transporter metallochaperone ArsD |
| 10426_chromosome | *Phytobacter ursingii* | Pu-PT4e | | arsA | contig_2 | 2765380 | 2767128 | + | arsenite efflux transporter ATPase | plus | STRESS | METAL | ARSENIC | ARSENITE | BLASTX | 583 | 583 | 100 | 99,14 | 583 | AAB09626.1 | arsenite efflux transporter ATPase subunit ArsA |
| 10426_chromosome | *Phytobacter ursingii* | Pu-PT4e | | arsB | contig_2 | 2767180 | 2768466 | + | arsenite efflux transporter membr | plus | STRESS | METAL | ARSENIC | ARSENITE | BLASTX | 429 | 429 | 100 | 98,37 | 429 | BAA24823.1 | arsenite efflux transporter membrane subunit ArsB |
| 10426_chromosome | *Phytobacter ursingii* | Pu-PT4e | | arsC | contig_2 | 2768482 | 2768904 | + | glutaredoxin-dependent arsenate | plus | STRESS | METAL | ARSENIC | ARSENATE | BLASTX | 141 | 141 | 100 | 99,29 | 141 | AAB09628.1 | glutaredoxin-dependent arsenate reductase |
| 10426_chromosome | *Phytobacter ursingii* | Pu-PT4e | | arsC | contig_2 | 3152954 | 3153376 | - | glutaredoxin-dependent arsenate | plus | STRESS | METAL | ARSENIC | ARSENATE | BLASTX | 141 | 141 | 100 | 99,29 | 141 | AAB09628.1 | glutaredoxin-dependent arsenate reductase |
| 10426_chromosome | *Phytobacter ursingii* | Pu-PT4e | | arsB | contig_2 | 3153392 | 3154678 | - | arsenite efflux transporter membr | plus | STRESS | METAL | ARSENIC | ARSENITE | BLASTX | 429 | 429 | 100 | 98,37 | 429 | BAA24823.1 | arsenite efflux transporter membrane subunit ArsB |
| 10426_chromosome | *Phytobacter ursingii* | Pu-PT4e | | arsA | contig_2 | 3154730 | 3156478 | - | arsenite efflux transporter ATPase | plus | STRESS | METAL | ARSENIC | ARSENITE | BLASTX | 583 | 583 | 100 | 99,14 | 583 | AAB09626.1 | arsenite efflux transporter ATPase subunit ArsA |
| 10426_chromosome | *Phytobacter ursingii* | Pu-PT4e | | arsD | contig_2 | 3156499 | 3156858 | - | arsenite efflux transporter metallo | plus | STRESS | METAL | ARSENIC | ARSENITE | BLASTX | 120 | 120 | 100 | 98,33 | 120 | AAB09625.1 | arsenite efflux transporter metallochaperone ArsD |
| 10426_chromosome | *Phytobacter ursingii* | Pu-PT4e | | arsR | contig_2 | 3156909 | 3157259 | - | As(III)-sensing metalloregulatory | plus | STRESS | METAL | ARSENIC | ARSENIC | EXACTX | 117 | 117 | 100 | 100 | 117 | AAB09624.1 | As(III)-sensing metalloregulatory transcriptional repressor ArsR |
| 10426_chromosome | *Phytobacter ursingii* | Pu-PT4e | | fieF | contig_2 | 5534930 | 5535802 | - | CDF family cation-efflux transpor | plus | STRESS | METAL | NA | NA | BLASTX | 291 | 300 | 97 | 87,97 | 291 | BAB89353.1 | CDF family cation-efflux transporter FieF |
| 10426_plasmid_2 | *Phytobacter ursingii* | Pu-PT4e | 11 | aph(3')-Ia | contig_3 | 47151 | 47963 | + | aminoglycoside O-phosphotransf | core | AMR | AMR | AMINOGLYCOSIDE | KANAMYCIN | BLASTX | 271 | 271 | 100 | 99,26 | 271 | WP_000018329. | aminoglycoside O-phosphotransferase APH(3')-Ia |
| 10426_plasmid_2 | *Phytobacter ursingii* | Pu-PT4e | 11 | merC | contig_3 | 54381 | 54800 | - | organomercurial transporter MerC | plus | STRESS | METAL | MERCURY | ORGANOMERCURY | EXACTX | 140 | 140 | 100 | 100 | 140 | AAC33908.1 | organomercurial transporter MerC |
| 10426_plasmid_2 | *Phytobacter ursingii* | Pu-PT4e | 11 | merP | contig_3 | 54839 | 55111 | - | mercury resistance system peripl | plus | STRESS | METAL | MERCURY | MERCURY | BLASTX | 91 | 91 | 100 | 90,11 | 91 | AAC38219.1 | mercury resistance system periplasmic binding protein MerP |
| 10426_plasmid_2 | *Phytobacter ursingii* | Pu-PT4e | 11 | merT | contig_3 | 55128 | 55475 | - | mercuric transport protein MerT | plus | STRESS | METAL | MERCURY | MERCURY | EXACTX | 116 | 116 | 100 | 100 | 116 | AAB59075.1 | mercuric transport protein MerT |
| 10426_plasmid_2 | *Phytobacter ursingii* | Pu-PT4e | 11 | merR | contig_3 | 55547 | 55978 | + | mercury resistance transcriptiona | plus | STRESS | METAL | MERCURY | MERCURY | BLASTX | 144 | 144 | 100 | 93,75 | 144 | CAA77320.1 | mercury resistance transcriptional regulator MerR |
| 10426_plasmid_2 | *Phytobacter ursingii* | Pu-PT4e | 11 | blaTEM | contig_3 | 61803 | 62657 | + | TEM family class A beta-lactamas | core | AMR | AMR | BETA-LACTAM | BETA-LACTAM | BLASTX | 285 | 286 | 100 | 99,65 | 286 | WP_000027057. | broad-spectrum class A beta-lactamase TEM-1 |
| 10426_plasmid_2 | *Phytobacter ursingii* | Pu-PT4e | 11 | aac(3)-IIe | contig_3 | 62802 | 63659 | + | aminoglycoside N-acetyltransfera | core | AMR | AMR | AMINOGLYCOSIDE | GENTAMICIN | EXACTX | 286 | 286 | 100 | 100 | 286 | WP_000557452. | aminoglycoside N-acetyltransferase AAC(3)-IIe |
| 10426_plasmid_2 | *Phytobacter ursingii* | Pu-PT4e | 11 | pcoS | contig_3 | 73923 | 75320 | - | copper resistance membrane spa | plus | STRESS | METAL | COPPER | COPPER | BLASTX | 466 | 466 | 100 | 98,71 | 466 | CAA58530.1 | copper resistance membrane spanning protein PcoS |
| 10426_plasmid_2 | *Phytobacter ursingii* | Pu-PT4e | 11 | pcoR | contig_3 | 75320 | 75997 | - | copper response regulator transc | plus | STRESS | METAL | COPPER | COPPER | EXACTX | 226 | 226 | 100 | 100 | 226 | CAA58529.1 | copper response regulator transcription factor PcoR |
| 10426_plasmid_2 | *Phytobacter ursingii* | Pu-PT4e | 11 | pcoD | contig_3 | 76055 | 76981 | - | copper resistance inner membran | plus | STRESS | METAL | COPPER | COPPER | EXACTX | 309 | 309 | 100 | 100 | 309 | CAA58528.1 | copper resistance inner membrane protein PcoD |
| 10426_plasmid_2 | *Phytobacter ursingii* | Pu-PT4e | 11 | pcoC | contig_3 | 76989 | 77366 | - | copper resistance system metallo | plus | STRESS | METAL | COPPER | COPPER | EXACTX | 126 | 126 | 100 | 100 | 126 | CAA58527.1 | copper resistance system metallochaperone PcoC |
| 10426_plasmid_2 | *Phytobacter ursingii* | Pu-PT4e | 11 | pcoB | contig_3 | 77409 | 78296 | - | copper-binding protein PcoB | plus | STRESS | METAL | COPPER | COPPER | BLASTX | 296 | 296 | 100 | 99,66 | 296 | CAA58526.1 | copper-binding protein PcoB |
| 10426_plasmid_2 | *Phytobacter ursingii* | Pu-PT4e | 11 | pcoA | contig_3 | 78305 | 80119 | - | multicopper oxidase PcoA | plus | STRESS | METAL | COPPER | COPPER | EXACTX | 605 | 605 | 100 | 100 | 605 | CAA58525.1 | multicopper oxidase PcoA |
| 10426_plasmid_2 | *Phytobacter ursingii* | Pu-PT4e | 11 | silP | contig_3 | 82104 | 84572 | - | Ag(+)-translocating P-type ATPas | plus | STRESS | METAL | SILVER | SILVER | BLASTX | 823 | 824 | 100 | 98,54 | 824 | AAD11750.1 | Ag(+)-translocating P-type ATPase SilP |
| 10426_plasmid_2 | *Phytobacter ursingii* | Pu-PT4e | 11 | silA | contig_3 | 85200 | 88343 | - | Cu(+)/Ag(+) efflux RND transport | plus | STRESS | METAL | COPPER/SILVER | COPPER/SILVER | BLASTX | 1048 | 1048 | 100 | 99,14 | 1048 | AAD11749.1 | Cu(+)/Ag(+) efflux RND transporter permease subunit SilA |
| 10426_plasmid_2 | *Phytobacter ursingii* | Pu-PT4e | 11 | silB | contig_3 | 88357 | 89646 | - | Cu(+)/Ag(+) efflux RND transport | plus | STRESS | METAL | COPPER/SILVER | COPPER/SILVER | BLASTX | 430 | 430 | 100 | 96,05 | 430 | AAD11748.1 | Cu(+)/Ag(+) efflux RND transporter periplasmic adaptor subunit Si |
| 10426_plasmid_2 | *Phytobacter ursingii* | Pu-PT4e | 11 | silF | contig_3 | 89763 | 90113 | - | Cu(+)/Ag(+) efflux RND transport | plus | STRESS | METAL | COPPER/SILVER | COPPER/SILVER | BLASTX | 117 | 117 | 100 | 96,58 | 117 | KGL71342.1 | Cu(+)/Ag(+) efflux RND transporter periplasmic metallochaperone |
| 10426_plasmid_2 | *Phytobacter ursingii* | Pu-PT4e | 11 | silC | contig_3 | 90146 | 91528 | - | Cu(+)/Ag(+) efflux RND transport | plus | STRESS | METAL | COPPER/SILVER | COPPER/SILVER | BLASTX | 461 | 461 | 100 | 96,96 | 461 | SPD-PT96884.1 | Cu(+)/Ag(+) efflux RND transporter outer membrane channel SilC |
| 10426_plasmid_2 | *Phytobacter ursingii* | Pu-PT4e | 11 | silR | contig_3 | 91717 | 92394 | + | copper/silver response regulator | plus | STRESS | METAL | COPPER/SILVER | COPPER/SILVER | BLASTX | 226 | 226 | 100 | 97,79 | 226 | SPD-PT96883.1 | copper/silver response regulator transcription factor SilR |
| 10426_plasmid_2 | *Phytobacter ursingii* | Pu-PT4e | 11 | silS | contig_3 | 92390 | 93844 | + | copper/silver sensor histidine kina | plus | STRESS | METAL | COPPER/SILVER | COPPER/SILVER | BLASTX | 485 | 491 | 98,78 | 98,14 | 485 | SPD-PT96882.1 | copper/silver sensor histidine kinase SilS |
| 10426_plasmid_2 | *Phytobacter ursingii* | Pu-PT4e | 11 | merR | contig_3 | 136511 | 136936 | - | mercury resistance transcriptiona | plus | STRESS | METAL | MERCURY | MERCURY | BLASTX | 142 | 144 | 98,61 | 92,96 | 142 | CAA77320.1 | mercury resistance transcriptional regulator MerR |
| 10426_plasmid_2 | *Phytobacter ursingii* | Pu-PT4e | 11 | merT | contig_3 | 137041 | 137385 | + | mercuric transport protein MerT | plus | STRESS | METAL | MERCURY | MERCURY | BLASTX | 115 | 116 | 99,14 | 99,13 | 115 | CAA70196.1 | mercuric transport protein MerT |
| 10426_plasmid_2 | *Phytobacter ursingii* | Pu-PT4e | 11 | merA | contig_3 | 138171 | 139853 | + | mercury(II) reductase | plus | STRESS | METAL | MERCURY | MERCURY | BLASTX | 561 | 561 | 100 | 93,23 | 561 | ACU65296.1 | mercury(II) reductase |
| 10426_plasmid_2 | *Phytobacter ursingii* | Pu-PT4e | 11 | merD | contig_3 | 139874 | 140236 | + | mercury resistance co-regulator M | plus | STRESS | METAL | MERCURY | MERCURY | BLASTX | 121 | 121 | 100 | 90,08 | 121 | AAC38221.1 | mercury resistance co-regulator MerD |
| 10426_plasmid_2 | *Phytobacter ursingii* | Pu-PT4e | 11 | merE | contig_3 | 140236 | 140469 | + | broad-spectrum mercury transpor | plus | STRESS | METAL | MERCURY | MERCURY | BLASTX | 78 | 78 | 100 | 96,15 | 78 | AAC38236.1 | broad-spectrum mercury transporter MerE |
| 10466_chromosome | *Phytobacter ursingii* | Pu-PT4e | | hsp20 | S639072_KC:i:1526793 | 1662 | 2228 | + | small heat shock protein sHSP20 | plus | STRESS | HEAT | NA | NA | EXACTX | 189 | 189 | 100 | 100 | 189 | CDY80020.1 | small heat shock protein sHSP20 |
| 10466_chromosome | *Phytobacter ursingii* | Pu-PT4e | | clpK | S639072_KC:i:1526793 | 2337 | 5123 | + | heat shock survival AAA family AT | plus | STRESS | HEAT | NA | NA | BLASTX | 929 | 949 | 97,89 | 99,25 | 929 | ASF80763.1 | heat shock survival AAA family ATPase ClpK |
| 10466_chromosome | *Phytobacter ursingii* | Pu-PT4e | | fieF | S656634_KC:i:20988988 | 69211 | 70083 | + | CDF family cation-efflux transpor | plus | STRESS | METAL | NA | NA | BLASTX | 291 | 300 | 97 | 87,97 | 291 | BAB89353.1 | CDF family cation-efflux transporter FieF |
| 10466_plasmid_0 | *Phytobacter ursingii* | Pu-PT4e | 13 | silS | S651622_KC:i:8981847 | 7645 | 9099 | - | copper/silver sensor histidine kina | plus | STRESS | METAL | COPPER/SILVER | COPPER/SILVER | BLASTX | 485 | 491 | 98,78 | 98,14 | 485 | SPD-PT96882.1 | copper/silver sensor histidine kinase SilS |
| 10466_plasmid_0 | *Phytobacter ursingii* | Pu-PT4e | 13 | silR | S651622_KC:i:8981847 | 9095 | 9772 | - | copper/silver response regulator | plus | STRESS | METAL | COPPER/SILVER | COPPER/SILVER | BLASTX | 226 | 226 | 100 | 97,79 | 226 | SPD-PT96883.1 | copper/silver response regulator transcription factor SilR |
| 10466_plasmid_0 | *Phytobacter ursingii* | Pu-PT4e | 13 | silC | S651622_KC:i:8981847 | 9961 | 11343 | + | Cu(+)/Ag(+) efflux RND transport | plus | STRESS | METAL | COPPER/SILVER | COPPER/SILVER | BLASTX | 461 | 461 | 100 | 96,96 | 461 | SPD-PT96884.1 | Cu(+)/Ag(+) efflux RND transporter outer membrane channel SilC |
| 10466_plasmid_0 | *Phytobacter ursingii* | Pu-PT4e | 13 | silF | S651622_KC:i:8981847 | 11376 | 11726 | + | Cu(+)/Ag(+) efflux RND transport | plus | STRESS | METAL | COPPER/SILVER | COPPER/SILVER | BLASTX | 117 | 117 | 100 | 96,58 | 117 | KGL71342.1 | Cu(+)/Ag(+) efflux RND transporter periplasmic metallochaperone |
| 10466_plasmid_0 | *Phytobacter ursingii* | Pu-PT4e | 13 | silB | S651622_KC:i:8981847 | 11843 | 13132 | + | Cu(+)/Ag(+) efflux RND transport | plus | STRESS | METAL | COPPER/SILVER | COPPER/SILVER | BLASTX | 430 | 430 | 100 | 96,05 | 430 | AAD11748.1 | Cu(+)/Ag(+) efflux RND transporter periplasmic adaptor subunit Si |
| 10466_plasmid_0 | *Phytobacter ursingii* | Pu-PT4e | 13 | silA | S651622_KC:i:8981847 | 13146 | 16289 | + | Cu(+)/Ag(+) efflux RND transport | plus | STRESS | METAL | COPPER/SILVER | COPPER/SILVER | BLASTX | 1048 | 1048 | 100 | 99,14 | 1048 | AAD11749.1 | Cu(+)/Ag(+) efflux RND transporter permease subunit SilA |
| 10466_plasmid_0 | *Phytobacter ursingii* | Pu-PT4e | 13 | silP | S651622_KC:i:8981847 | 16917 | 19385 | + | Ag(+)-translocating P-type ATPas | plus | STRESS | METAL | SILVER | SILVER | BLASTX | 823 | 824 | 100 | 98,54 | 824 | AAD11750.1 | Ag(+)-translocating P-type ATPase SilP |
| 10466_plasmid_0 | *Phytobacter ursingii* | Pu-PT4e | 13 | pcoA | S651622_KC:i:8981847 | 21370 | 23184 | + | multicopper oxidase PcoA | plus | STRESS | METAL | COPPER | COPPER | EXACTX | 605 | 605 | 100 | 100 | 605 | CAA58525.1 | multicopper oxidase PcoA |
| 10466_plasmid_0 | *Phytobacter ursingii* | Pu-PT4e | 13 | pcoB | S651622_KC:i:8981847 | 23193 | 24080 | + | copper-binding protein PcoB | plus | STRESS | METAL | COPPER | COPPER | BLASTX | 296 | 296 | 100 | 99,66 | 296 | CAA58526.1 | copper-binding protein PcoB |
| 10466_plasmid_0 | *Phytobacter ursingii* | Pu-PT4e | 13 | pcoC | S651622_KC:i:8981847 | 24123 | 24500 | + | copper resistance system metallo | plus | STRESS | METAL | COPPER | COPPER | EXACTX | 126 | 126 | 100 | 100 | 126 | CAA58527.1 | copper resistance system metallochaperone PcoC |
| 10466_plasmid_0 | *Phytobacter ursingii* | Pu-PT4e | 13 | pcoD | S651622_KC:i:8981847 | 24508 | 25434 | + | copper resistance inner membran | plus | STRESS | METAL | COPPER | COPPER | EXACTX | 309 | 309 | 100 | 100 | 309 | CAA58528.1 | copper resistance inner membrane protein PcoD |
| 10466_plasmid_0 | *Phytobacter ursingii* | Pu-PT4e | 13 | pcoR | S651622_KC:i:8981847 | 25492 | 26169 | + | copper response regulator transc | plus | STRESS | METAL | COPPER | COPPER | EXACTX | 226 | 226 | 100 | 100 | 226 | CAA58529.1 | copper response regulator transcription factor PcoR |
| 10466_plasmid_0 | *Phytobacter ursingii* | Pu-PT4e | 13 | pcoS | S651622_KC:i:8981847 | 26169 | 27566 | + | copper resistance membrane spa | plus | STRESS | METAL | COPPER | COPPER | BLASTX | 466 | 466 | 100 | 98,71 | 466 | CAA58530.1 | copper resistance membrane spanning protein PcoS |

| | | | | | | | | | | | | | | | | | | | | | | |
|---|---|---|---|---|---|---|---|---|---|---|---|---|---|---|---|---|---|---|---|---|---|---|
| 10466_plasmid_0 | *Phytobacter ursingii* | Pu-PT4e | 13 | arsC | S656630_KC:i:4969760 | 4210 | 4632 | - | glutaredoxin-dependent arsenate | plus | STRESS | METAL | ARSENIC | ARSENATE | BLASTX | 141 | 141 | 100 | 99,29 | 141 | AAB09628.1 | glutaredoxin-dependent arsenate reductase |
| 10466_plasmid_0 | *Phytobacter ursingii* | Pu-PT4e | 13 | arsB | S656630_KC:i:4969760 | 4648 | 5934 | - | arsenite efflux transporter membr | plus | STRESS | METAL | ARSENIC | ARSENITE | BLASTX | 429 | 429 | 100 | 98,37 | 429 | BAA24823.1 | arsenite efflux transporter membrane subunit ArsB |
| 10466_plasmid_0 | *Phytobacter ursingii* | Pu-PT4e | 13 | arsA | S656630_KC:i:4969760 | 5986 | 7734 | - | arsenite efflux transporter ATPase | plus | STRESS | METAL | ARSENIC | ARSENITE | BLASTX | 583 | 583 | 100 | 99,14 | 583 | AAB09626.1 | arsenite efflux transporter ATPase subunit ArsA |
| 10466_plasmid_0 | *Phytobacter ursingii* | Pu-PT4e | 13 | arsD | S656630_KC:i:4969760 | 7755 | 8114 | - | arsenite efflux transporter metallo | plus | STRESS | METAL | ARSENIC | ARSENITE | BLASTX | 120 | 120 | 100 | 98,33 | 120 | AAB09625.1 | arsenite efflux transporter metallochaperone ArsD |
| 10466_plasmid_0 | *Phytobacter ursingii* | Pu-PT4e | 13 | arsR | S656630_KC:i:4969760 | 8165 | 8515 | - | As(III)-sensing metalloregulatory | plus | STRESS | METAL | ARSENIC | ARSENIC | EXACTX | 117 | 117 | 100 | 100 | 117 | AAB09624.1 | As(III)-sensing metalloregulatory transcriptional repressor ArsR |
| 10466_plasmid_1 | *Phytobacter ursingii* | Pu-PT4e | 11 | aph(3')-Ia | S383079_KC:i:595401 | 1283 | 2095 | - | aminoglycoside O-phosphotransf | core | AMR | AMR | AMINOGLYCOSIDE | KANAMYCIN | BLASTX | 271 | 271 | 100 | 99,26 | 271 | WP_000018329. | aminoglycoside O-phosphotransferase APH(3')-Ia |
| 10466_plasmid_1 | *Phytobacter ursingii* | Pu-PT4e | 11 | merR | S622228_KC:i:2632825 | 353 | 778 | - | mercury resistance transcriptiona | plus | STRESS | METAL | MERCURY | MERCURY | BLASTX | 142 | 144 | 98,61 | 92,96 | 142 | CAA77320.1 | mercury resistance transcriptional regulator MerR |
| 10466_plasmid_1 | *Phytobacter ursingii* | Pu-PT4e | 11 | merT | S622228_KC:i:2632825 | 883 | 1227 | + | mercuric transport protein MerT | plus | STRESS | METAL | MERCURY | MERCURY | BLASTX | 115 | 116 | 99,14 | 99,13 | 115 | CAA70196.1 | mercuric transport protein MerT |
| 10466_plasmid_1 | *Phytobacter ursingii* | Pu-PT4e | 11 | merA | S622228_KC:i:2632825 | 2013 | 3695 | + | mercury(II) reductase | plus | STRESS | METAL | MERCURY | MERCURY | BLASTX | 561 | 561 | 100 | 93,23 | 561 | ACU65296.1 | mercury(II) reductase |
| 10466_plasmid_1 | *Phytobacter ursingii* | Pu-PT4e | 11 | merD | S622228_KC:i:2632825 | 3716 | 4078 | + | mercury resistance co-regulator M | plus | STRESS | METAL | MERCURY | MERCURY | BLASTX | 121 | 121 | 100 | 90,08 | 121 | AAC38221.1 | mercury resistance co-regulator MerD |
| 10466_plasmid_1 | *Phytobacter ursingii* | Pu-PT4e | 11 | merE | S622228_KC:i:2632825 | 4078 | 4311 | + | broad-spectrum mercury transpor | plus | STRESS | METAL | MERCURY | MERCURY | BLASTX | 78 | 78 | 100 | 96,15 | 78 | AAC38236.1 | broad-spectrum mercury transporter MerE |
| 10466_plasmid_1 | *Phytobacter ursingii* | Pu-PT4e | 11 | blaTEM | S645856_KC:i:2837166 | 4546 | 5400 | + | TEM family class A beta-lactamas | core | AMR | AMR | BETA-LACTAM | BETA-LACTAM | BLASTX | 285 | 286 | 100 | 99,65 | 286 | WP_000027057. | broad-spectrum class A beta-lactamase TEM-1 |
| 10466_plasmid_1 | *Phytobacter ursingii* | Pu-PT4e | 11 | aac(3)-IIe | S645856_KC:i:2837166 | 5545 | 6402 | + | aminoglycoside N-acetyltransfera | core | AMR | AMR | AMINOGLYCOSIDE | GENTAMICIN | EXACTX | 286 | 286 | 100 | 100 | 286 | WP_000557452. | aminoglycoside N-acetyltransferase AAC(3)-IIe |
| 10466_plasmid_1 | *Phytobacter ursingii* | Pu-PT4e | 11 | merC | S651460_KC:i:1814975 | 4469 | 4888 | - | organomercurial transporter MerC | plus | STRESS | METAL | MERCURY | ORGANOMERCURY | EXACTX | 140 | 140 | 100 | 100 | 140 | AAC33908.1 | organomercurial transporter MerC |
| 10466_plasmid_1 | *Phytobacter ursingii* | Pu-PT4e | 11 | merP | S651460_KC:i:1814975 | 4927 | 5199 | - | mercury resistance system peripl | plus | STRESS | METAL | MERCURY | MERCURY | BLASTX | 91 | 91 | 100 | 90,11 | 91 | AAC38219.1 | mercury resistance system periplasmic binding protein MerP |
| 10466_plasmid_1 | *Phytobacter ursingii* | Pu-PT4e | 11 | merT | S651460_KC:i:1814975 | 5216 | 5563 | - | mercuric transport protein MerT | plus | STRESS | METAL | MERCURY | MERCURY | EXACTX | 116 | 116 | 100 | 100 | 116 | AAB59075.1 | mercuric transport protein MerT |
| 10466_plasmid_1 | *Phytobacter ursingii* | Pu-PT4e | 11 | merR | S651460_KC:i:1814975 | 5635 | 6066 | + | mercury resistance transcriptiona | plus | STRESS | METAL | MERCURY | MERCURY | BLASTX | 144 | 144 | 100 | 93,75 | 144 | CAA77320.1 | mercury resistance transcriptional regulator MerR |
| 11020_chromosome | *Phytobacter diazotrophicus* | PD-PT1 | | silS | contig_1 | 2062366 | 2063835 | - | copper/silver sensor histidine kina | plus | STRESS | METAL | COPPER/SILVER | COPPER/SILVER | BLASTX | 490 | 491 | 99,8 | 98,78 | 490 | SPD-PT96882.1 | copper/silver sensor histidine kinase SilS |
| 11020_chromosome | *Phytobacter diazotrophicus* | PD-PT1 | | silR | contig_1 | 2063831 | 2064508 | - | copper/silver response regulator | plus | STRESS | METAL | COPPER/SILVER | COPPER/SILVER | BLASTX | 226 | 226 | 100 | 97,79 | 226 | SPD-PT96883.1 | copper/silver response regulator transcription factor SilR |
| 11020_chromosome | *Phytobacter diazotrophicus* | PD-PT1 | | silC | contig_1 | 2064698 | 2066080 | + | Cu(+)/Ag(+) efflux RND transport | plus | STRESS | METAL | COPPER/SILVER | COPPER/SILVER | BLASTX | 461 | 461 | 100 | 96,96 | 461 | SPD-PT96884.1 | Cu(+)/Ag(+) efflux RND transporter outer membrane channel SilC |
| 11020_chromosome | *Phytobacter diazotrophicus* | PD-PT1 | | silF | contig_1 | 2066113 | 2066463 | + | Cu(+)/Ag(+) efflux RND transport | plus | STRESS | METAL | COPPER/SILVER | COPPER/SILVER | BLASTX | 117 | 117 | 100 | 96,58 | 117 | KGL71342.1 | Cu(+)/Ag(+) efflux RND transporter periplasmic metallochaperone |
| 11020_chromosome | *Phytobacter diazotrophicus* | PD-PT1 | | silB | contig_1 | 2066580 | 2067869 | + | Cu(+)/Ag(+) efflux RND transport | plus | STRESS | METAL | COPPER/SILVER | COPPER/SILVER | BLASTX | 430 | 430 | 100 | 96,28 | 430 | AAD11748.1 | Cu(+)/Ag(+) efflux RND transporter periplasmic adaptor subunit Si |
| 11020_chromosome | *Phytobacter diazotrophicus* | PD-PT1 | | silA | contig_1 | 2067883 | 2071026 | + | Cu(+)/Ag(+) efflux RND transport | plus | STRESS | METAL | COPPER/SILVER | COPPER/SILVER | BLASTX | 1048 | 1048 | 100 | 99,33 | 1048 | AAD11749.1 | Cu(+)/Ag(+) efflux RND transporter permease subunit SilA |
| 11020_chromosome | *Phytobacter diazotrophicus* | PD-PT1 | | silP | contig_1 | 2071654 | 2074122 | + | Ag(+)-translocating P-type ATPas | plus | STRESS | METAL | SILVER | SILVER | BLASTX | 823 | 824 | 100 | 98,3 | 824 | AAD11750.1 | Ag(+)-translocating P-type ATPase SilP |
| 11020_chromosome | *Phytobacter diazotrophicus* | PD-PT1 | | pcoA | contig_1 | 2076107 | 2077921 | + | multicopper oxidase PcoA | plus | STRESS | METAL | COPPER | COPPER | EXACTX | 605 | 605 | 100 | 100 | 605 | CAA58525.1 | multicopper oxidase PcoA |
| 11020_chromosome | *Phytobacter diazotrophicus* | PD-PT1 | | pcoB | contig_1 | 2077930 | 2078817 | + | copper-binding protein PcoB | plus | STRESS | METAL | COPPER | COPPER | EXACTX | 296 | 296 | 100 | 100 | 296 | CAA58526.1 | copper-binding protein PcoB |
| 11020_chromosome | *Phytobacter diazotrophicus* | PD-PT1 | | pcoC | contig_1 | 2078860 | 2079237 | + | copper resistance system metallo | plus | STRESS | METAL | COPPER | COPPER | EXACTX | 126 | 126 | 100 | 100 | 126 | CAA58527.1 | copper resistance system metallochaperone PcoC |
| 11020_chromosome | *Phytobacter diazotrophicus* | PD-PT1 | | pcoD | contig_1 | 2079245 | 2080171 | + | copper resistance inner membran | plus | STRESS | METAL | COPPER | COPPER | BLASTX | 309 | 309 | 100 | 99,68 | 309 | CAA58528.1 | copper resistance inner membrane protein PcoD |
| 11020_chromosome | *Phytobacter diazotrophicus* | PD-PT1 | | pcoR | contig_1 | 2080229 | 2080906 | + | copper response regulator transc | plus | STRESS | METAL | COPPER | COPPER | BLASTX | 226 | 226 | 100 | 99,56 | 226 | CAA58529.1 | copper response regulator transcription factor PcoR |
| 11020_chromosome | *Phytobacter diazotrophicus* | PD-PT1 | | pcoS | contig_1 | 2080906 | 2082303 | + | copper resistance membrane spa | plus | STRESS | METAL | COPPER | COPPER | BLASTX | 466 | 466 | 100 | 98,71 | 466 | CAA58530.1 | copper resistance membrane spanning protein PcoS |
| 11020_chromosome | *Phytobacter diazotrophicus* | PD-PT1 | | arsC | contig_1 | 2520694 | 2521116 | + | glutaredoxin-dependent arsenate | plus | STRESS | METAL | ARSENIC | ARSENATE | BLASTX | 141 | 141 | 100 | 92,2 | 141 | BAA24824.1 | glutaredoxin-dependent arsenate reductase |
| 11020_chromosome | *Phytobacter diazotrophicus* | PD-PT1 | | oqxA | contig_1 | 3249773 | 3250945 | + | multidrug efflux RND transporter | core | AMR | AMR | PHENICOL/QUINOLO | PHENICOL/QUINOL | BLASTX | 391 | 391 | 100 | 90,54 | 391 | WP_002914189. | multidrug efflux RND transporter periplasmic adaptor subunit OqxA |
| 11020_chromosome | *Phytobacter diazotrophicus* | PD-PT1 | | oqxB | contig_1 | 3250972 | 3254121 | + | multidrug efflux RND transporter | core | AMR | AMR | PHENICOL/QUINOLO | PHENICOL/QUINOL | BLASTX | 1050 | 1050 | 100 | 97,05 | 1050 | WP_004174783. | multidrug efflux RND transporter permease subunit OqxB5 |
| 11020_chromosome | *Phytobacter diazotrophicus* | PD-PT1 | | fieF | contig_1 | 5612422 | 5613297 | - | CDF family cation-efflux transpor | plus | STRESS | METAL | NA | NA | BLASTX | 292 | 300 | 97,33 | 88,36 | 292 | BAE77395.1 | CDF family cation-efflux transporter FieF |
| 11020_plasmid_AC288 | *Phytobacter diazotrophicus* | PD-PT1 | 19 | sul1 | contig_3 | 3649 | 4485 | - | sulfonamide-resistant dihydropter | core | AMR | AMR | SULFONAMIDE | SULFONAMIDE | EXACTX | 279 | 279 | 100 | 100 | 279 | WP_000259031. | sulfonamide-resistant dihydropteroate synthase Sul1 |
| 11020_plasmid_AC288 | *Phytobacter diazotrophicus* | PD-PT1 | 19 | qacE | contig_3 | 4482 | 4760 | - | quaternary ammonium compound | core | STRESS | BIOCIDE | QUATERNARY AMM | QUATERNARY AMM | PARTIALX | 93 | 115 | 80,87 | 98,92 | 93 | WP_000679427. | quaternary ammonium compound efflux SMR transporter QacE de |
| 11020_plasmid_AC288 | *Phytobacter diazotrophicus* | PD-PT1 | 19 | blaDHA-7 | contig_3 | 5831 | 6967 | + | extended-spectrum class C beta- | core | AMR | AMR | BETA-LACTAM | CEPHALOSPORIN | ALLELEX | 379 | 379 | 100 | 100 | 379 | WP_058648119. | extended-spectrum class C beta-lactamase DHA-7 |
| 11020_plasmid_AC288 | *Phytobacter diazotrophicus* | PD-PT1 | 19 | qnrB4 | contig_3 | 11094 | 11735 | + | quinolone resistance pentapeptid | core | AMR | AMR | QUINOLONE | QUINOLONE | ALLELEX | 214 | 214 | 100 | 100 | 214 | WP_017900990. | quinolone resistance pentapeptide repeat protein QnrB4 |
| 11020_plasmid_1 | *Phytobacter diazotrophicus* | PD-PT1 | 1 | blaTEM-1 | contig_2 | 17602 | 18459 | + | broad-spectrum class A beta-lacta | core | AMR | AMR | BETA-LACTAM | BETA-LACTAM | ALLELEX | 286 | 286 | 100 | 100 | 286 | WP_000027057. | broad-spectrum class A beta-lactamase TEM-1 |
| 11020_plasmid_1 | *Phytobacter diazotrophicus* | PD-PT1 | 1 | merR | contig_2 | 25058 | 25483 | - | mercury resistance transcriptiona | plus | STRESS | METAL | MERCURY | MERCURY | BLASTX | 142 | 144 | 98,61 | 92,96 | 142 | CAA77320.1 | mercury resistance transcriptional regulator MerR |
| 11020_plasmid_1 | *Phytobacter diazotrophicus* | PD-PT1 | 1 | merT | contig_2 | 25573 | 25917 | + | mercuric transport protein MerT | plus | STRESS | METAL | MERCURY | MERCURY | BLASTX | 115 | 116 | 99,14 | 99,13 | 115 | CAA70196.1 | mercuric transport protein MerT |
| 11020_plasmid_1 | *Phytobacter diazotrophicus* | PD-PT1 | 1 | merA | contig_2 | 26703 | 28385 | + | mercury(II) reductase | plus | STRESS | METAL | MERCURY | MERCURY | BLASTX | 561 | 561 | 100 | 93,05 | 561 | ACU65296.1 | mercury(II) reductase |
| 11020_plasmid_1 | *Phytobacter diazotrophicus* | PD-PT1 | 1 | merD | contig_2 | 28406 | 28768 | + | mercury resistance co-regulator M | plus | STRESS | METAL | MERCURY | MERCURY | BLASTX | 121 | 121 | 100 | 90,08 | 121 | AAC38221.1 | mercury resistance co-regulator MerD |
| 11020_plasmid_1 | *Phytobacter diazotrophicus* | PD-PT1 | 1 | merE | contig_2 | 28768 | 29001 | + | broad-spectrum mercury transpor | plus | STRESS | METAL | MERCURY | MERCURY | BLASTX | 78 | 78 | 100 | 96,15 | 78 | AAC38236.1 | broad-spectrum mercury transporter MerE |
| 11020_plasmid_1 | *Phytobacter diazotrophicus* | PD-PT1 | 1 | aac(6')-IIc | contig_2 | 41392 | 41970 | + | aminoglycoside N-acetyltransfera | core | AMR | AMR | AMINOGLYCOSIDE | GENTAMICIN/KANA | EXACTX | 193 | 193 | 100 | 100 | 193 | WP_012695484. | aminoglycoside N-acetyltransferase AAC(6')-IIc |
| 11020_plasmid_1 | *Phytobacter diazotrophicus* | PD-PT1 | 1 | aac(3)-IIg | contig_2 | 44058 | 44864 | + | aminoglycoside N-acetyltransfera | core | AMR | AMR | AMINOGLYCOSIDE | GENTAMICIN | EXACTX | 269 | 269 | 100 | 100 | 269 | WP_012695485. | aminoglycoside N-acetyltransferase AAC(3)-IIg |
| 11020_plasmid_1 | *Phytobacter diazotrophicus* | PD-PT1 | 1 | arr | contig_2 | 44995 | 45405 | + | NAD(+)--rifampin ADP-ribosyltran | core | AMR | AMR | RIFAMYCIN | RIFAMYCIN | EXACTX | 137 | 137 | 100 | 100 | 137 | WP_012695486. | NAD(+)--rifampin ADP-ribosyltransferase |
| 11020_plasmid_1 | *Phytobacter diazotrophicus* | PD-PT1 | 1 | ere(A) | contig_2 | 46289 | 47326 | + | EreA family erythromycin esteras | core | AMR | AMR | MACROLIDE | ERYTHROMYCIN | PARTIALX | 346 | 408 | 84,8 | 100 | 346 | WP_021566672. | EreA family erythromycin esterase |
| 11020_plasmid_1 | *Phytobacter diazotrophicus* | PD-PT1 | 1 | qacEdelta1 | contig_2 | 47512 | 47856 | + | quaternary ammonium compound | core | STRESS | BIOCIDE | QUATERNARY AMM | QUATERNARY AMM | ALLELEX | 115 | 115 | 100 | 100 | 115 | WP_000679427. | quaternary ammonium compound efflux SMR transporter QacE de |
| 11020_plasmid_1 | *Phytobacter diazotrophicus* | PD-PT1 | 1 | sul1 | contig_2 | 47853 | 48689 | + | sulfonamide-resistant dihydropter | core | AMR | AMR | SULFONAMIDE | SULFONAMIDE | EXACTX | 279 | 279 | 100 | 100 | 279 | WP_000259031. | sulfonamide-resistant dihydropteroate synthase Sul1 |
| 11020_plasmid_1 | *Phytobacter diazotrophicus* | PD-PT1 | 1 | qnrB4 | contig_2 | 57413 | 58054 | - | quinolone resistance pentapeptid | core | AMR | AMR | QUINOLONE | QUINOLONE | ALLELEX | 214 | 214 | 100 | 100 | 214 | WP_017900990. | quinolone resistance pentapeptide repeat protein QnrB4 |
| 11020_plasmid_1 | *Phytobacter diazotrophicus* | PD-PT1 | 1 | blaDHA-7 | contig_2 | 62181 | 63317 | - | extended-spectrum class C beta- | core | AMR | AMR | BETA-LACTAM | CEPHALOSPORIN | ALLELEX | 379 | 379 | 100 | 100 | 379 | WP_058648119. | extended-spectrum class C beta-lactamase DHA-7 |
| 11020_plasmid_1 | *Phytobacter diazotrophicus* | PD-PT1 | 1 | qacE | contig_2 | 64613 | 64897 | + | quaternary ammonium compound | core | STRESS | BIOCIDE | QUATERNARY AMM | QUATERNARY AMM | PARTIALX | 95 | 115 | 82,61 | 95,79 | 95 | WP_000679427. | quaternary ammonium compound efflux SMR transporter QacE de |
| 11020_plasmid_1 | *Phytobacter diazotrophicus* | PD-PT1 | 1 | sul1 | contig_2 | 64894 | 65730 | + | sulfonamide-resistant dihydropter | core | AMR | AMR | SULFONAMIDE | SULFONAMIDE | EXACTX | 279 | 279 | 100 | 100 | 279 | WP_000259031. | sulfonamide-resistant dihydropteroate synthase Sul1 |
| 11020_plasmid_1 | *Phytobacter diazotrophicus* | PD-PT1 | 1 | blaSHV-12 | contig_2 | 70724 | 71581 | - | extended-spectrum class A beta-l | core | AMR | AMR | BETA-LACTAM | CEFIDEROCOL/CEF | ALLELEX | 286 | 286 | 100 | 100 | 286 | WP_002904004. | extended-spectrum class A beta-lactamase SHV-12 |
| 1166_chromosome | *Phytobacter diazotrophicus* | PD-PT1 | | oqxB | contig_1 | 1060736 | 1063885 | - | multidrug efflux RND transporter | core | AMR | AMR | PHENICOL/QUINOLO | PHENICOL/QUINOL | BLASTX | 1050 | 1050 | 100 | 97,05 | 1050 | WP_004174783. | multidrug efflux RND transporter permease subunit OqxB5 |
| 1166_chromosome | *Phytobacter diazotrophicus* | PD-PT1 | | oqxA | contig_1 | 1063912 | 1065084 | - | multidrug efflux RND transporter | core | AMR | AMR | PHENICOL/QUINOLO | PHENICOL/QUINOL | BLASTX | 391 | 391 | 100 | 90,54 | 391 | WP_002914189. | multidrug efflux RND transporter periplasmic adaptor subunit OqxA |
| 1166_chromosome | *Phytobacter diazotrophicus* | PD-PT1 | | arsC | contig_1 | 1797088 | 1797510 | - | glutaredoxin-dependent arsenate | plus | STRESS | METAL | ARSENIC | ARSENATE | BLASTX | 141 | 141 | 100 | 92,2 | 141 | BAA24824.1 | glutaredoxin-dependent arsenate reductase |
| 1166_chromosome | *Phytobacter diazotrophicus* | PD-PT1 | | pcoS | contig_1 | 2236967 | 2238364 | - | copper resistance membrane spa | plus | STRESS | METAL | COPPER | COPPER | BLASTX | 466 | 466 | 100 | 98,71 | 466 | CAA58530.1 | copper resistance membrane spanning protein PcoS |
| 1166_chromosome | *Phytobacter diazotrophicus* | PD-PT1 | | pcoR | contig_1 | 2238364 | 2239041 | - | copper response regulator transc | plus | STRESS | METAL | COPPER | COPPER | BLASTX | 226 | 226 | 100 | 99,56 | 226 | CAA58529.1 | copper response regulator transcription factor PcoR |
| 1166_chromosome | *Phytobacter diazotrophicus* | PD-PT1 | | pcoD | contig_1 | 2239099 | 2240025 | - | copper resistance inner membran | plus | STRESS | METAL | COPPER | COPPER | BLASTX | 309 | 309 | 100 | 99,68 | 309 | CAA58528.1 | copper resistance inner membrane protein PcoD |
| 1166_chromosome | *Phytobacter diazotrophicus* | PD-PT1 | | pcoC | contig_1 | 2240033 | 2240410 | - | copper resistance system metallo | plus | STRESS | METAL | COPPER | COPPER | EXACTX | 126 | 126 | 100 | 100 | 126 | CAA58527.1 | copper resistance system metallochaperone PcoC |
| 1166_chromosome | *Phytobacter diazotrophicus* | PD-PT1 | | pcoB | contig_1 | 2240453 | 2241340 | - | copper-binding protein PcoB | plus | STRESS | METAL | COPPER | COPPER | EXACTX | 296 | 296 | 100 | 100 | 296 | CAA58526.1 | copper-binding protein PcoB |
| 1166_chromosome | *Phytobacter diazotrophicus* | PD-PT1 | | pcoA | contig_1 | 2241349 | 2243163 | - | multicopper oxidase PcoA | plus | STRESS | METAL | COPPER | COPPER | EXACTX | 605 | 605 | 100 | 100 | 605 | CAA58525.1 | multicopper oxidase PcoA |
| 1166_chromosome | *Phytobacter diazotrophicus* | PD-PT1 | | silP | contig_1 | 2245148 | 2247616 | - | Ag(+)-translocating P-type ATPas | plus | STRESS | METAL | SILVER | SILVER | BLASTX | 823 | 824 | 100 | 98,3 | 824 | AAD11750.1 | Ag(+)-translocating P-type ATPase SilP |
| 1166_chromosome | *Phytobacter diazotrophicus* | PD-PT1 | | silA | contig_1 | 2248244 | 2251387 | - | Cu(+)/Ag(+) efflux RND transport | plus | STRESS | METAL | COPPER/SILVER | COPPER/SILVER | BLASTX | 1048 | 1048 | 100 | 99,33 | 1048 | AAD11749.1 | Cu(+)/Ag(+) efflux RND transporter permease subunit SilA |
| 1166_chromosome | *Phytobacter diazotrophicus* | PD-PT1 | | silB | contig_1 | 2251401 | 2252690 | - | Cu(+)/Ag(+) efflux RND transport | plus | STRESS | METAL | COPPER/SILVER | COPPER/SILVER | BLASTX | 430 | 430 | 100 | 96,28 | 430 | AAD11748.1 | Cu(+)/Ag(+) efflux RND transporter periplasmic adaptor subunit Si |
| 1166_chromosome | *Phytobacter diazotrophicus* | PD-PT1 | | silF | contig_1 | 2252807 | 2253157 | - | Cu(+)/Ag(+) efflux RND transport | plus | STRESS | METAL | COPPER/SILVER | COPPER/SILVER | BLASTX | 117 | 117 | 100 | 96,58 | 117 | KGL71342.1 | Cu(+)/Ag(+) efflux RND transporter periplasmic metallochaperone |
| 1166_chromosome | *Phytobacter diazotrophicus* | PD-PT1 | | silC | contig_1 | 2253190 | 2254572 | - | Cu(+)/Ag(+) efflux RND transport | plus | STRESS | METAL | COPPER/SILVER | COPPER/SILVER | BLASTX | 461 | 461 | 100 | 96,96 | 461 | SPD-PT96884.1 | Cu(+)/Ag(+) efflux RND transporter outer membrane channel SilC |
| 1166_chromosome | *Phytobacter diazotrophicus* | PD-PT1 | | silR | contig_1 | 2254762 | 2255439 | + | copper/silver response regulator | plus | STRESS | METAL | COPPER/SILVER | COPPER/SILVER | BLASTX | 226 | 226 | 100 | 97,79 | 226 | SPD-PT96883.1 | copper/silver response regulator transcription factor SilR |
| 1166_chromosome | *Phytobacter diazotrophicus* | PD-PT1 | | silS | contig_1 | 2255435 | 2256904 | + | copper/silver sensor histidine kina | plus | STRESS | METAL | COPPER/SILVER | COPPER/SILVER | BLASTX | 490 | 491 | 99,8 | 98,78 | 490 | SPD-PT96882.1 | copper/silver sensor histidine kinase SilS |
| 1166_chromosome | *Phytobacter diazotrophicus* | PD-PT1 | | fieF | contig_1 | 4426813 | 4427688 | + | CDF family cation-efflux transpor | plus | STRESS | METAL | NA | NA | BLASTX | 292 | 300 | 97,33 | 88,36 | 292 | BAE77395.1 | CDF family cation-efflux transporter FieF |
| 1166_plasmid_1 | *Phytobacter diazotrophicus* | PD-PT1 | 1 | blaTEM-1 | contig_2 | 17602 | 18459 | + | broad-spectrum class A beta-lacta | core | AMR | AMR | BETA-LACTAM | BETA-LACTAM | ALLELEX | 286 | 286 | 100 | 100 | 286 | WP_000027057. | broad-spectrum class A beta-lactamase TEM-1 |
| 1166_plasmid_1 | *Phytobacter diazotrophicus* | PD-PT1 | 1 | merR | contig_2 | 25058 | 25483 | - | mercury resistance transcriptiona | plus | STRESS | METAL | MERCURY | MERCURY | BLASTX | 142 | 144 | 98,61 | 92,96 | 142 | CAA77320.1 | mercury resistance transcriptional regulator MerR |
| 1166_plasmid_1 | *Phytobacter diazotrophicus* | PD-PT1 | 1 | merT | contig_2 | 25573 | 25917 | + | mercuric transport protein MerT | plus | STRESS | METAL | MERCURY | MERCURY | BLASTX | 115 | 116 | 99,14 | 99,13 | 115 | CAA70196.1 | mercuric transport protein MerT |
| 1166_plasmid_1 | *Phytobacter diazotrophicus* | PD-PT1 | 1 | merA | contig_2 | 26703 | 28385 | + | mercury(II) reductase | plus | STRESS | METAL | MERCURY | MERCURY | BLASTX | 561 | 561 | 100 | 93,05 | 561 | ACU65296.1 | mercury(II) reductase |
| 1166_plasmid_1 | *Phytobacter diazotrophicus* | PD-PT1 | 1 | merD | contig_2 | 28406 | 28768 | + | mercury resistance co-regulator M | plus | STRESS | METAL | MERCURY | MERCURY | BLASTX | 121 | 121 | 100 | 90,08 | 121 | AAC38221.1 | mercury resistance co-regulator MerD |
| 1166_plasmid_1 | *Phytobacter diazotrophicus* | PD-PT1 | 1 | merE | contig_2 | 28768 | 29001 | + | broad-spectrum mercury transpor | plus | STRESS | METAL | MERCURY | MERCURY | BLASTX | 78 | 78 | 100 | 96,15 | 78 | AAC38236.1 | broad-spectrum mercury transporter MerE |
| 1166_plasmid_1 | *Phytobacter diazotrophicus* | PD-PT1 | 1 | aac(6')-IIc | contig_2 | 41392 | 41970 | + | aminoglycoside N-acetyltransfera | core | AMR | AMR | AMINOGLYCOSIDE | GENTAMICIN/KANA | EXACTX | 193 | 193 | 100 | 100 | 193 | WP_012695484. | aminoglycoside N-acetyltransferase AAC(6')-IIc |
| 1166_plasmid_1 | *Phytobacter diazotrophicus* | PD-PT1 | 1 | aac(3)-IIg | contig_2 | 44058 | 44864 | + | aminoglycoside N-acetyltransfera | core | AMR | AMR | AMINOGLYCOSIDE | GENTAMICIN | EXACTX | 269 | 269 | 100 | 100 | 269 | WP_012695485. | aminoglycoside N-acetyltransferase AAC(3)-IIg |
| 1166_plasmid_1 | *Phytobacter diazotrophicus* | PD-PT1 | 1 | arr | contig_2 | 44995 | 45405 | + | NAD(+)--rifampin ADP-ribosyltran | core | AMR | AMR | RIFAMYCIN | RIFAMYCIN | EXACTX | 137 | 137 | 100 | 100 | 137 | WP_012695486. | NAD(+)--rifampin ADP-ribosyltransferase |
| 1166_plasmid_1 | *Phytobacter diazotrophicus* | PD-PT1 | 1 | ere(A) | contig_2 | 46289 | 47326 | + | EreA family erythromycin esteras | core | AMR | AMR | MACROLIDE | ERYTHROMYCIN | PARTIALX | 346 | 408 | 84,8 | 100 | 346 | WP_021566672. | EreA family erythromycin esterase |
| 1166_plasmid_1 | *Phytobacter diazotrophicus* | PD-PT1 | 1 | qacEdelta1 | contig_2 | 47512 | 47856 | + | quaternary ammonium compound | core | STRESS | BIOCIDE | QUATERNARY AMM | QUATERNARY AMM | ALLELEX | 115 | 115 | 100 | 100 | 115 | WP_000679427. | quaternary ammonium compound efflux SMR transporter QacE de |
| 1166_plasmid_1 | *Phytobacter diazotrophicus* | PD-PT1 | 1 | sul1 | contig_2 | 47853 | 48689 | + | sulfonamide-resistant dihydropter | core | AMR | AMR | SULFONAMIDE | SULFONAMIDE | EXACTX | 279 | 279 | 100 | 100 | 279 | WP_000259031. | sulfonamide-resistant dihydropteroate synthase Sul1 |
| 1166_plasmid_1 | *Phytobacter diazotrophicus* | PD-PT1 | 1 | qnrB4 | contig_2 | 57413 | 58054 | - | quinolone resistance pentapeptid | core | AMR | AMR | QUINOLONE | QUINOLONE | ALLELEX | 214 | 214 | 100 | 100 | 214 | WP_017900990. | quinolone resistance pentapeptide repeat protein QnrB4 |
| 1166_plasmid_1 | *Phytobacter diazotrophicus* | PD-PT1 | 1 | blaDHA-7 | contig_2 | 62181 | 63317 | - | extended-spectrum class C beta- | core | AMR | AMR | BETA-LACTAM | CEPHALOSPORIN | ALLELEX | 379 | 379 | 100 | 100 | 379 | WP_058648119. | extended-spectrum class C beta-lactamase DHA-7 |
| 1166_plasmid_1 | *Phytobacter diazotrophicus* | PD-PT1 | 1 | qacE | contig_2 | 64613 | 64897 | + | quaternary ammonium compound | core | STRESS | BIOCIDE | QUATERNARY AMM | QUATERNARY AMM | PARTIALX | 95 | 115 | 82,61 | 95,79 | 95 | WP_000679427. | quaternary ammonium compound efflux SMR transporter QacE de |
| 1166_plasmid_1 | *Phytobacter diazotrophicus* | PD-PT1 | 1 | sul1 | contig_2 | 64894 | 65730 | + | sulfonamide-resistant dihydropter | core | AMR | AMR | SULFONAMIDE | SULFONAMIDE | EXACTX | 279 | 279 | 100 | 100 | 279 | WP_000259031. | sulfonamide-resistant dihydropteroate synthase Sul1 |
| 1166_plasmid_1 | *Phytobacter diazotrophicus* | PD-PT1 | 1 | blaSHV-12 | contig_2 | 70724 | 71581 | - | extended-spectrum class A beta-l | core | AMR | AMR | BETA-LACTAM | CEFIDEROCOL/CEF | ALLELEX | 286 | 286 | 100 | 100 | 286 | WP_002904004. | extended-spectrum class A beta-lactamase SHV-12 |
| 12383_chromosome | *Phytobacter diazotrophicus* | PD-PT1 | | silS | contig_1 | 2063461 | 2064930 | - | copper/silver sensor histidine kina | plus | STRESS | METAL | COPPER/SILVER | COPPER/SILVER | BLASTX | 490 | 491 | 99,8 | 98,78 | 490 | SPD-PT96882.1 | copper/silver sensor histidine kinase SilS |
| 12383_chromosome | *Phytobacter diazotrophicus* | PD-PT1 | | silR | contig_1 | 2064926 | 2065603 | - | copper/silver response regulator | plus | STRESS | METAL | COPPER/SILVER | COPPER/SILVER | BLASTX | 226 | 226 | 100 | 97,79 | 226 | SPD-PT96883.1 | copper/silver response regulator transcription factor SilR |

| | | | | | | | | | | | | | | | | | | | | | | |
|---|---|---|---|---|---|---|---|---|---|---|---|---|---|---|---|---|---|---|---|---|---|---|
| 12383_chromosome | *Phytobacter diazotrophicus* | PD-PT1 | | silC | contig_1 | 2065793 | 2067175 | + | Cu(+)/Ag(+) efflux RND transport | plus | STRESS | METAL | COPPER/SILVER | COPPER/SILVER | BLASTX | 461 | 461 | 100 | 96,96 | 461 | SPD-PT96884.1 | Cu(+)/Ag(+) efflux RND transporter outer membrane channel SilC |
| 12383_chromosome | *Phytobacter diazotrophicus* | PD-PT1 | | silF | contig_1 | 2067208 | 2067558 | + | Cu(+)/Ag(+) efflux RND transport | plus | STRESS | METAL | COPPER/SILVER | COPPER/SILVER | BLASTX | 117 | 117 | 100 | 96,58 | 117 | KGL71342.1 | Cu(+)/Ag(+) efflux RND transporter periplasmic metallochaperone |
| 12383_chromosome | *Phytobacter diazotrophicus* | PD-PT1 | | silB | contig_1 | 2067675 | 2068964 | + | Cu(+)/Ag(+) efflux RND transport | plus | STRESS | METAL | COPPER/SILVER | COPPER/SILVER | BLASTX | 430 | 430 | 100 | 96,28 | 430 | AAD11748.1 | Cu(+)/Ag(+) efflux RND transporter periplasmic adaptor subunit Si |
| 12383_chromosome | *Phytobacter diazotrophicus* | PD-PT1 | | silA | contig_1 | 2068978 | 2072121 | + | Cu(+)/Ag(+) efflux RND transport | plus | STRESS | METAL | COPPER/SILVER | COPPER/SILVER | BLASTX | 1048 | 1048 | 100 | 99,33 | 1048 | AAD11749.1 | Cu(+)/Ag(+) efflux RND transporter permease subunit SilA |
| 12383_chromosome | *Phytobacter diazotrophicus* | PD-PT1 | | silP | contig_1 | 2072749 | 2075217 | + | Ag(+)-translocating P-type ATPas | plus | STRESS | METAL | SILVER | SILVER | BLASTX | 823 | 824 | 100 | 98,3 | 824 | AAD11750.1 | Ag(+)-translocating P-type ATPase SilP |
| 12383_chromosome | *Phytobacter diazotrophicus* | PD-PT1 | | pcoA | contig_1 | 2077202 | 2079016 | + | multicopper oxidase PcoA | plus | STRESS | METAL | COPPER | COPPER | EXACTX | 605 | 605 | 100 | 100 | 605 | CAA58525.1 | multicopper oxidase PcoA |
| 12383_chromosome | *Phytobacter diazotrophicus* | PD-PT1 | | pcoB | contig_1 | 2079025 | 2079912 | + | copper-binding protein PcoB | plus | STRESS | METAL | COPPER | COPPER | EXACTX | 296 | 296 | 100 | 100 | 296 | CAA58526.1 | copper-binding protein PcoB |
| 12383_chromosome | *Phytobacter diazotrophicus* | PD-PT1 | | pcoC | contig_1 | 2079955 | 2080332 | + | copper resistance system metallo | plus | STRESS | METAL | COPPER | COPPER | EXACTX | 126 | 126 | 100 | 100 | 126 | CAA58527.1 | copper resistance system metallochaperone PcoC |
| 12383_chromosome | *Phytobacter diazotrophicus* | PD-PT1 | | pcoD | contig_1 | 2080340 | 2081266 | + | copper resistance inner membran | plus | STRESS | METAL | COPPER | COPPER | BLASTX | 309 | 309 | 100 | 99,68 | 309 | CAA58528.1 | copper resistance inner membrane protein PcoD |
| 12383_chromosome | *Phytobacter diazotrophicus* | PD-PT1 | | pcoR | contig_1 | 2081324 | 2082001 | + | copper response regulator transc | plus | STRESS | METAL | COPPER | COPPER | BLASTX | 226 | 226 | 100 | 99,56 | 226 | CAA58529.1 | copper response regulator transcription factor PcoR |
| 12383_chromosome | *Phytobacter diazotrophicus* | PD-PT1 | | pcoS | contig_1 | 2082001 | 2083398 | + | copper resistance membrane spa | plus | STRESS | METAL | COPPER | COPPER | BLASTX | 466 | 466 | 100 | 98,71 | 466 | CAA58530.1 | copper resistance membrane spanning protein PcoS |
| 12383_chromosome | *Phytobacter diazotrophicus* | PD-PT1 | | arsC | contig_1 | 2522847 | 2523269 | + | glutaredoxin-dependent arsenate | plus | STRESS | METAL | ARSENIC | ARSENATE | BLASTX | 141 | 141 | 100 | 92,2 | 141 | BAA24824.1 | glutaredoxin-dependent arsenate reductase |
| 12383_chromosome | *Phytobacter diazotrophicus* | PD-PT1 | | oqxA | contig_1 | 3258607 | 3259779 | + | multidrug efflux RND transporter | core | AMR | AMR | PHENICOL/QUINOLO | PHENICOL/QUINOL | BLASTX | 391 | 391 | 100 | 90,54 | 391 | WP_002914189. | multidrug efflux RND transporter periplasmic adaptor subunit OqxA |
| 12383_chromosome | *Phytobacter diazotrophicus* | PD-PT1 | | oqxB | contig_1 | 3259806 | 3262955 | + | multidrug efflux RND transporter | core | AMR | AMR | PHENICOL/QUINOLO | PHENICOL/QUINOL | BLASTX | 1050 | 1050 | 100 | 97,05 | 1050 | WP_004174783. | multidrug efflux RND transporter permease subunit OqxB5 |
| 12383_chromosome | *Phytobacter diazotrophicus* | PD-PT1 | | fieF | contig_1 | 5673800 | 5674675 | - | CDF family cation-efflux transpor | plus | STRESS | METAL | NA | NA | BLASTX | 292 | 300 | 97,33 | 88,36 | 292 | BAE77395.1 | CDF family cation-efflux transporter FieF |
| 12388_chromosome | *Phytobacter diazotrophicus* | PD-PT1 | | fieF | S11191_KC:i:14145031 | 63674 | 64549 | - | CDF family cation-efflux transpor | plus | STRESS | METAL | NA | NA | BLASTX | 292 | 300 | 97,33 | 88,36 | 292 | BAE77395.1 | CDF family cation-efflux transporter FieF |
| 12388_chromosome | *Phytobacter diazotrophicus* | PD-PT1 | | oqxB | S11647_KC:i:1165695 | 3691 | 6840 | - | multidrug efflux RND transporter | core | AMR | AMR | PHENICOL/QUINOLO | PHENICOL/QUINOL | BLASTX | 1050 | 1050 | 100 | 97,05 | 1050 | WP_004174783. | multidrug efflux RND transporter permease subunit OqxB5 |
| 12388_chromosome | *Phytobacter diazotrophicus* | PD-PT1 | | oqxA | S11647_KC:i:1165695 | 6867 | 8039 | - | multidrug efflux RND transporter | core | AMR | AMR | PHENICOL/QUINOLO | PHENICOL/QUINOL | BLASTX | 391 | 391 | 100 | 90,54 | 391 | WP_002914189. | multidrug efflux RND transporter periplasmic adaptor subunit OqxA |
| 12388_chromosome | *Phytobacter diazotrophicus* | PD-PT1 | | arsC | S7229_KC:i:6567320 | 41372 | 41794 | + | glutaredoxin-dependent arsenate | plus | STRESS | METAL | ARSENIC | ARSENATE | BLASTX | 141 | 141 | 100 | 92,2 | 141 | BAA24824.1 | glutaredoxin-dependent arsenate reductase |
| 12388_chromosome | *Phytobacter diazotrophicus* | PD-PT1 | | silS | S7545_KC:i:2326272 | 5103 | 6572 | - | copper/silver sensor histidine kina | plus | STRESS | METAL | COPPER/SILVER | COPPER/SILVER | BLASTX | 490 | 491 | 99,8 | 98,78 | 490 | SPD-PT96882.1 | copper/silver sensor histidine kinase SilS |
| 12388_chromosome | *Phytobacter diazotrophicus* | PD-PT1 | | silR | S7545_KC:i:2326272 | 6568 | 7245 | - | copper/silver response regulator | plus | STRESS | METAL | COPPER/SILVER | COPPER/SILVER | BLASTX | 226 | 226 | 100 | 97,79 | 226 | SPD-PT96883.1 | copper/silver response regulator transcription factor SilR |
| 12388_chromosome | *Phytobacter diazotrophicus* | PD-PT1 | | silC | S7545_KC:i:2326272 | 7435 | 8817 | + | Cu(+)/Ag(+) efflux RND transport | plus | STRESS | METAL | COPPER/SILVER | COPPER/SILVER | BLASTX | 461 | 461 | 100 | 96,96 | 461 | SPD-PT96884.1 | Cu(+)/Ag(+) efflux RND transporter outer membrane channel SilC |
| 12388_chromosome | *Phytobacter diazotrophicus* | PD-PT1 | | silF | S7545_KC:i:2326272 | 8850 | 9200 | + | Cu(+)/Ag(+) efflux RND transport | plus | STRESS | METAL | COPPER/SILVER | COPPER/SILVER | BLASTX | 117 | 117 | 100 | 96,58 | 117 | KGL71342.1 | Cu(+)/Ag(+) efflux RND transporter periplasmic metallochaperone |
| 12388_chromosome | *Phytobacter diazotrophicus* | PD-PT1 | | silB | S7545_KC:i:2326272 | 9317 | 10606 | + | Cu(+)/Ag(+) efflux RND transport | plus | STRESS | METAL | COPPER/SILVER | COPPER/SILVER | BLASTX | 430 | 430 | 100 | 96,28 | 430 | AAD11748.1 | Cu(+)/Ag(+) efflux RND transporter periplasmic adaptor subunit Si |
| 12388_chromosome | *Phytobacter diazotrophicus* | PD-PT1 | | silA | S7545_KC:i:2326272 | 10620 | 13763 | + | Cu(+)/Ag(+) efflux RND transport | plus | STRESS | METAL | COPPER/SILVER | COPPER/SILVER | BLASTX | 1048 | 1048 | 100 | 99,33 | 1048 | AAD11749.1 | Cu(+)/Ag(+) efflux RND transporter permease subunit SilA |
| 12388_chromosome | *Phytobacter diazotrophicus* | PD-PT1 | | silP | S7545_KC:i:2326272 | 14391 | 16859 | + | Ag(+)-translocating P-type ATPas | plus | STRESS | METAL | SILVER | SILVER | BLASTX | 823 | 824 | 100 | 98,3 | 824 | AAD11750.1 | Ag(+)-translocating P-type ATPase SilP |
| 12388_chromosome | *Phytobacter diazotrophicus* | PD-PT1 | | pcoA | S7545_KC:i:2326272 | 18844 | 20658 | + | multicopper oxidase PcoA | plus | STRESS | METAL | COPPER | COPPER | EXACTX | 605 | 605 | 100 | 100 | 605 | CAA58525.1 | multicopper oxidase PcoA |
| 12388_chromosome | *Phytobacter diazotrophicus* | PD-PT1 | | pcoB | S7545_KC:i:2326272 | 20667 | 21554 | + | copper-binding protein PcoB | plus | STRESS | METAL | COPPER | COPPER | EXACTX | 296 | 296 | 100 | 100 | 296 | CAA58526.1 | copper-binding protein PcoB |
| 12388_chromosome | *Phytobacter diazotrophicus* | PD-PT1 | | pcoC | S7545_KC:i:2326272 | 21597 | 21974 | + | copper resistance system metallo | plus | STRESS | METAL | COPPER | COPPER | EXACTX | 126 | 126 | 100 | 100 | 126 | CAA58527.1 | copper resistance system metallochaperone PcoC |
| 12388_chromosome | *Phytobacter diazotrophicus* | PD-PT1 | | pcoD | S7545_KC:i:2326272 | 21982 | 22908 | + | copper resistance inner membran | plus | STRESS | METAL | COPPER | COPPER | BLASTX | 309 | 309 | 100 | 99,68 | 309 | CAA58528.1 | copper resistance inner membrane protein PcoD |
| 12388_chromosome | *Phytobacter diazotrophicus* | PD-PT1 | | pcoR | S7545_KC:i:2326272 | 22966 | 23643 | + | copper response regulator transc | plus | STRESS | METAL | COPPER | COPPER | BLASTX | 226 | 226 | 100 | 99,56 | 226 | CAA58529.1 | copper response regulator transcription factor PcoR |
| 12388_chromosome | *Phytobacter diazotrophicus* | PD-PT1 | | pcoS | S7545_KC:i:2326272 | 23643 | 25040 | + | copper resistance membrane spa | plus | STRESS | METAL | COPPER | COPPER | BLASTX | 466 | 466 | 100 | 98,71 | 466 | CAA58530.1 | copper resistance membrane spanning protein PcoS |
| 12388_plasmid_0 | *Phytobacter diazotrophicus* | PD-PT1 | 1 | sul1 | S11081_KC:i:1202751 | 719 | 1555 | - | sulfonamide-resistant dihydropter | core | AMR | AMR | SULFONAMIDE | SULFONAMIDE | EXACTX | 279 | 279 | 100 | 100 | 279 | WP_000259031. | sulfonamide-resistant dihydropteroate synthase Sul1 |
| 12388_plasmid_0 | *Phytobacter diazotrophicus* | PD-PT1 | 1 | qacEdelta1 | S11081_KC:i:1202751 | 1552 | 1896 | - | quaternary ammonium compound | core | STRESS | BIOCIDE | QUATERNARY AMM | QUATERNARY AMM | ALLELEX | 115 | 115 | 100 | 100 | 115 | WP_000679427. | quaternary ammonium compound efflux SMR transporter QacE de |
| 12388_plasmid_0 | *Phytobacter diazotrophicus* | PD-PT1 | 1 | ere(A) | S11081_KC:i:1202751 | 2082 | 3119 | - | EreA family erythromycin esteras | core | AMR | AMR | MACROLIDE | ERYTHROMYCIN | PARTIALX | 346 | 408 | 84,8 | 100 | 346 | WP_021566672. | EreA family erythromycin esterase |
| 12388_plasmid_0 | *Phytobacter diazotrophicus* | PD-PT1 | 1 | arr | S11081_KC:i:1202751 | 4003 | 4413 | - | NAD(+)--rifampin ADP-ribosyltran | core | AMR | AMR | RIFAMYCIN | RIFAMYCIN | EXACTX | 137 | 137 | 100 | 100 | 137 | WP_012695486. | NAD(+)--rifampin ADP-ribosyltransferase |
| 12388_plasmid_0 | *Phytobacter diazotrophicus* | PD-PT1 | 1 | aac(3)-IIg | S11081_KC:i:1202751 | 4544 | 5350 | - | aminoglycoside N-acetyltransfera | core | AMR | AMR | AMINOGLYCOSIDE | GENTAMICIN | EXACTX | 269 | 269 | 100 | 100 | 269 | WP_012695485. | aminoglycoside N-acetyltransferase AAC(3)-IIg |
| 12388_plasmid_0 | *Phytobacter diazotrophicus* | PD-PT1 | 1 | aac(6')-IIc | S11081_KC:i:1202751 | 7438 | 8016 | - | aminoglycoside N-acetyltransfera | core | AMR | AMR | AMINOGLYCOSIDE | GENTAMICIN/KANA | EXACTX | 193 | 193 | 100 | 100 | 193 | WP_012695484. | aminoglycoside N-acetyltransferase AAC(6')-IIc |
| 12388_plasmid_0 | *Phytobacter diazotrophicus* | PD-PT1 | 1 | blaSHV-12 | S3373_KC:i:556243 | 150 | 1007 | + | extended-spectrum class A beta-l | core | AMR | AMR | BETA-LACTAM | CEFIDEROCOL/CEF | ALLELEX | 286 | 286 | 100 | 100 | 286 | WP_002904004. | extended-spectrum class A beta-lactamase SHV-12 |
| 12388_plasmid_0 | *Phytobacter diazotrophicus* | PD-PT1 | 1 | blaTEM-1 | S3647_KC:i:2616476 | 5693 | 6550 | + | broad-spectrum class A beta-lacta | core | AMR | AMR | BETA-LACTAM | BETA-LACTAM | ALLELEX | 286 | 286 | 100 | 100 | 286 | WP_000027057. | broad-spectrum class A beta-lactamase TEM-1 |
| 12388_plasmid_0 | *Phytobacter diazotrophicus* | PD-PT1 | 1 | merR | S3647_KC:i:2616476 | 13149 | 13574 | - | mercury resistance transcriptiona | plus | STRESS | METAL | MERCURY | MERCURY | BLASTX | 142 | 144 | 98,61 | 92,96 | 142 | CAA77320.1 | mercury resistance transcriptional regulator MerR |
| 12388_plasmid_0 | *Phytobacter diazotrophicus* | PD-PT1 | 1 | merT | S3647_KC:i:2616476 | 13664 | 14008 | + | mercuric transport protein MerT | plus | STRESS | METAL | MERCURY | MERCURY | BLASTX | 115 | 116 | 99,14 | 99,13 | 115 | CAA70196.1 | mercuric transport protein MerT |
| 12388_plasmid_0 | *Phytobacter diazotrophicus* | PD-PT1 | 1 | merA | S3647_KC:i:2616476 | 14794 | 16476 | + | mercury(II) reductase | plus | STRESS | METAL | MERCURY | MERCURY | BLASTX | 561 | 561 | 100 | 93,05 | 561 | ACU65296.1 | mercury(II) reductase |
| 12388_plasmid_0 | *Phytobacter diazotrophicus* | PD-PT1 | 1 | merD | S3647_KC:i:2616476 | 16497 | 16859 | + | mercury resistance co-regulator M | plus | STRESS | METAL | MERCURY | MERCURY | BLASTX | 121 | 121 | 100 | 90,08 | 121 | AAC38221.1 | mercury resistance co-regulator MerD |
| 12388_plasmid_0 | *Phytobacter diazotrophicus* | PD-PT1 | 1 | merE | S3647_KC:i:2616476 | 16859 | 17092 | + | broad-spectrum mercury transpor | plus | STRESS | METAL | MERCURY | MERCURY | BLASTX | 78 | 78 | 100 | 96,15 | 78 | AAC38236.1 | broad-spectrum mercury transporter MerE |
| 12383_plasmid_1 | *Phytobacter diazotrophicus* | PD-PT1 | 1 | merE | contig_2 | 2945 | 3178 | - | broad-spectrum mercury transpor | plus | STRESS | METAL | MERCURY | MERCURY | BLASTX | 78 | 78 | 100 | 96,15 | 78 | AAC38236.1 | broad-spectrum mercury transporter MerE |
| 12383_plasmid_1 | *Phytobacter diazotrophicus* | PD-PT1 | 1 | merD | contig_2 | 3178 | 3540 | - | mercury resistance co-regulator M | plus | STRESS | METAL | MERCURY | MERCURY | BLASTX | 121 | 121 | 100 | 90,08 | 121 | AAC38221.1 | mercury resistance co-regulator MerD |
| 12383_plasmid_1 | *Phytobacter diazotrophicus* | PD-PT1 | 1 | merA | contig_2 | 3561 | 5243 | - | mercury(II) reductase | plus | STRESS | METAL | MERCURY | MERCURY | BLASTX | 561 | 561 | 100 | 93,05 | 561 | ACU65296.1 | mercury(II) reductase |
| 12383_plasmid_1 | *Phytobacter diazotrophicus* | PD-PT1 | 1 | merT | contig_2 | 6029 | 6373 | - | mercuric transport protein MerT | plus | STRESS | METAL | MERCURY | MERCURY | BLASTX | 115 | 116 | 99,14 | 99,13 | 115 | CAA70196.1 | mercuric transport protein MerT |
| 12383_plasmid_1 | *Phytobacter diazotrophicus* | PD-PT1 | 1 | merR | contig_2 | 6463 | 6888 | + | mercury resistance transcriptiona | plus | STRESS | METAL | MERCURY | MERCURY | BLASTX | 142 | 144 | 98,61 | 92,96 | 142 | CAA77320.1 | mercury resistance transcriptional regulator MerR |
| 12383_plasmid_1 | *Phytobacter diazotrophicus* | PD-PT1 | 1 | blaTEM-1 | contig_2 | 13487 | 14344 | - | broad-spectrum class A beta-lacta | core | AMR | AMR | BETA-LACTAM | BETA-LACTAM | ALLELEX | 286 | 286 | 100 | 100 | 286 | WP_000027057. | broad-spectrum class A beta-lactamase TEM-1 |
| 12383_plasmid_1 | *Phytobacter diazotrophicus* | PD-PT1 | 1 | blaSHV-12 | contig_2 | 24311 | 25168 | - | extended-spectrum class A beta-l | core | AMR | AMR | BETA-LACTAM | CEFIDEROCOL/CEF | ALLELEX | 286 | 286 | 100 | 100 | 286 | WP_002904004. | extended-spectrum class A beta-lactamase SHV-12 |
| 13643_chromosome | *Phytobacter diazotrophicus* | PD-PT1 | | oqxB | contig_1 | 1752379 | 1755528 | - | multidrug efflux RND transporter | core | AMR | AMR | PHENICOL/QUINOLO | PHENICOL/QUINOL | BLASTX | 1050 | 1050 | 100 | 97,05 | 1050 | WP_004174783. | multidrug efflux RND transporter permease subunit OqxB5 |
| 13643_chromosome | *Phytobacter diazotrophicus* | PD-PT1 | | oqxA | contig_1 | 1755555 | 1756727 | - | multidrug efflux RND transporter | core | AMR | AMR | PHENICOL/QUINOLO | PHENICOL/QUINOL | BLASTX | 391 | 391 | 100 | 90,54 | 391 | WP_002914189. | multidrug efflux RND transporter periplasmic adaptor subunit OqxA |
| 13643_chromosome | *Phytobacter diazotrophicus* | PD-PT1 | | arsC | contig_1 | 2485381 | 2485803 | - | glutaredoxin-dependent arsenate | plus | STRESS | METAL | ARSENIC | ARSENATE | BLASTX | 141 | 141 | 100 | 92,2 | 141 | BAA24824.1 | glutaredoxin-dependent arsenate reductase |
| 13643_chromosome | *Phytobacter diazotrophicus* | PD-PT1 | | pcoS | contig_1 | 2925258 | 2926655 | - | copper resistance membrane spa | plus | STRESS | METAL | COPPER | COPPER | BLASTX | 466 | 466 | 100 | 98,71 | 466 | CAA58530.1 | copper resistance membrane spanning protein PcoS |
| 13643_chromosome | *Phytobacter diazotrophicus* | PD-PT1 | | pcoR | contig_1 | 2926655 | 2927332 | - | copper response regulator transc | plus | STRESS | METAL | COPPER | COPPER | BLASTX | 226 | 226 | 100 | 99,56 | 226 | CAA58529.1 | copper response regulator transcription factor PcoR |
| 13643_chromosome | *Phytobacter diazotrophicus* | PD-PT1 | | pcoD | contig_1 | 2927390 | 2928316 | - | copper resistance inner membran | plus | STRESS | METAL | COPPER | COPPER | BLASTX | 309 | 309 | 100 | 99,68 | 309 | CAA58528.1 | copper resistance inner membrane protein PcoD |
| 13643_chromosome | *Phytobacter diazotrophicus* | PD-PT1 | | pcoC | contig_1 | 2928324 | 2928701 | - | copper resistance system metallo | plus | STRESS | METAL | COPPER | COPPER | EXACTX | 126 | 126 | 100 | 100 | 126 | CAA58527.1 | copper resistance system metallochaperone PcoC |
| 13643_chromosome | *Phytobacter diazotrophicus* | PD-PT1 | | pcoB | contig_1 | 2928744 | 2929631 | - | copper-binding protein PcoB | plus | STRESS | METAL | COPPER | COPPER | EXACTX | 296 | 296 | 100 | 100 | 296 | CAA58526.1 | copper-binding protein PcoB |
| 13643_chromosome | *Phytobacter diazotrophicus* | PD-PT1 | | pcoA | contig_1 | 2929640 | 2931454 | - | multicopper oxidase PcoA | plus | STRESS | METAL | COPPER | COPPER | EXACTX | 605 | 605 | 100 | 100 | 605 | CAA58525.1 | multicopper oxidase PcoA |
| 13643_chromosome | *Phytobacter diazotrophicus* | PD-PT1 | | silP | contig_1 | 2933439 | 2935907 | - | Ag(+)-translocating P-type ATPas | plus | STRESS | METAL | SILVER | SILVER | BLASTX | 823 | 824 | 100 | 98,3 | 824 | AAD11750.1 | Ag(+)-translocating P-type ATPase SilP |
| 13643_chromosome | *Phytobacter diazotrophicus* | PD-PT1 | | silA | contig_1 | 2936535 | 2939678 | - | Cu(+)/Ag(+) efflux RND transport | plus | STRESS | METAL | COPPER/SILVER | COPPER/SILVER | BLASTX | 1048 | 1048 | 100 | 99,33 | 1048 | AAD11749.1 | Cu(+)/Ag(+) efflux RND transporter permease subunit SilA |
| 13643_chromosome | *Phytobacter diazotrophicus* | PD-PT1 | | silB | contig_1 | 2939692 | 2940981 | - | Cu(+)/Ag(+) efflux RND transport | plus | STRESS | METAL | COPPER/SILVER | COPPER/SILVER | BLASTX | 430 | 430 | 100 | 96,28 | 430 | AAD11748.1 | Cu(+)/Ag(+) efflux RND transporter periplasmic adaptor subunit Si |
| 13643_chromosome | *Phytobacter diazotrophicus* | PD-PT1 | | silF | contig_1 | 2941098 | 2941448 | - | Cu(+)/Ag(+) efflux RND transport | plus | STRESS | METAL | COPPER/SILVER | COPPER/SILVER | BLASTX | 117 | 117 | 100 | 96,58 | 117 | KGL71342.1 | Cu(+)/Ag(+) efflux RND transporter periplasmic metallochaperone |
| 13643_chromosome | *Phytobacter diazotrophicus* | PD-PT1 | | silC | contig_1 | 2941481 | 2942863 | - | Cu(+)/Ag(+) efflux RND transport | plus | STRESS | METAL | COPPER/SILVER | COPPER/SILVER | BLASTX | 461 | 461 | 100 | 96,96 | 461 | SPD-PT96884.1 | Cu(+)/Ag(+) efflux RND transporter outer membrane channel SilC |
| 13643_chromosome | *Phytobacter diazotrophicus* | PD-PT1 | | silR | contig_1 | 2943053 | 2943730 | + | copper/silver response regulator | plus | STRESS | METAL | COPPER/SILVER | COPPER/SILVER | BLASTX | 226 | 226 | 100 | 97,79 | 226 | SPD-PT96883.1 | copper/silver response regulator transcription factor SilR |
| 13643_chromosome | *Phytobacter diazotrophicus* | PD-PT1 | | silS | contig_1 | 2943726 | 2945195 | + | copper/silver sensor histidine kina | plus | STRESS | METAL | COPPER/SILVER | COPPER/SILVER | BLASTX | 490 | 491 | 99,8 | 98,78 | 490 | SPD-PT96882.1 | copper/silver sensor histidine kinase SilS |
| 13643_chromosome | *Phytobacter diazotrophicus* | PD-PT1 | | fieF | contig_1 | 5122945 | 5123820 | + | CDF family cation-efflux transpor | plus | STRESS | METAL | NA | NA | BLASTX | 292 | 300 | 97,33 | 88,36 | 292 | BAE77395.1 | CDF family cation-efflux transporter FieF |
| 13643_plasmid_1 | *Phytobacter diazotrophicus* | PD-PT1 | 1 | sul1 | contig_2 | 13457 | 14293 | - | sulfonamide-resistant dihydropter | core | AMR | AMR | SULFONAMIDE | SULFONAMIDE | EXACTX | 279 | 279 | 100 | 100 | 279 | WP_000259031. | sulfonamide-resistant dihydropteroate synthase Sul1 |
| 13643_plasmid_1 | *Phytobacter diazotrophicus* | PD-PT1 | 1 | qacEdelta1 | contig_2 | 14290 | 14634 | - | quaternary ammonium compound | core | STRESS | BIOCIDE | QUATERNARY AMM | QUATERNARY AMM | ALLELEX | 115 | 115 | 100 | 100 | 115 | WP_000679427. | quaternary ammonium compound efflux SMR transporter QacE de |
| 13643_plasmid_1 | *Phytobacter diazotrophicus* | PD-PT1 | 1 | ere(A) | contig_2 | 14820 | 15857 | - | EreA family erythromycin esteras | core | AMR | AMR | MACROLIDE | ERYTHROMYCIN | PARTIALX | 346 | 408 | 84,8 | 100 | 346 | WP_021566672. | EreA family erythromycin esterase |
| 13643_plasmid_1 | *Phytobacter diazotrophicus* | PD-PT1 | 1 | arr | contig_2 | 16741 | 17151 | - | NAD(+)--rifampin ADP-ribosyltran | core | AMR | AMR | RIFAMYCIN | RIFAMYCIN | EXACTX | 137 | 137 | 100 | 100 | 137 | WP_012695486. | NAD(+)--rifampin ADP-ribosyltransferase |
| 13643_plasmid_1 | *Phytobacter diazotrophicus* | PD-PT1 | 1 | aac(3)-IIg | contig_2 | 17282 | 18088 | - | aminoglycoside N-acetyltransfera | core | AMR | AMR | AMINOGLYCOSIDE | GENTAMICIN | EXACTX | 269 | 269 | 100 | 100 | 269 | WP_012695485. | aminoglycoside N-acetyltransferase AAC(3)-IIg |
| 13643_plasmid_1 | *Phytobacter diazotrophicus* | PD-PT1 | 1 | aac(6')-IIc | contig_2 | 20176 | 20754 | - | aminoglycoside N-acetyltransfera | core | AMR | AMR | AMINOGLYCOSIDE | GENTAMICIN/KANA | EXACTX | 193 | 193 | 100 | 100 | 193 | WP_012695484. | aminoglycoside N-acetyltransferase AAC(6')-IIc |
| 13643_plasmid_1 | *Phytobacter diazotrophicus* | PD-PT1 | 1 | merE | contig_2 | 33145 | 33378 | - | broad-spectrum mercury transpor | plus | STRESS | METAL | MERCURY | MERCURY | BLASTX | 78 | 78 | 100 | 96,15 | 78 | AAC38236.1 | broad-spectrum mercury transporter MerE |
| 13643_plasmid_1 | *Phytobacter diazotrophicus* | PD-PT1 | 1 | merD | contig_2 | 33378 | 33740 | - | mercury resistance co-regulator M | plus | STRESS | METAL | MERCURY | MERCURY | BLASTX | 121 | 121 | 100 | 90,08 | 121 | AAC38221.1 | mercury resistance co-regulator MerD |
| 13643_plasmid_1 | *Phytobacter diazotrophicus* | PD-PT1 | 1 | merA | contig_2 | 33761 | 35443 | - | mercury(II) reductase | plus | STRESS | METAL | MERCURY | MERCURY | BLASTX | 561 | 561 | 100 | 93,05 | 561 | ACU65296.1 | mercury(II) reductase |
| 13643_plasmid_1 | *Phytobacter diazotrophicus* | PD-PT1 | 1 | merT | contig_2 | 36229 | 36573 | - | mercuric transport protein MerT | plus | STRESS | METAL | MERCURY | MERCURY | BLASTX | 115 | 116 | 99,14 | 99,13 | 115 | CAA70196.1 | mercuric transport protein MerT |
| 13643_plasmid_1 | *Phytobacter diazotrophicus* | PD-PT1 | 1 | merR | contig_2 | 36663 | 37088 | + | mercury resistance transcriptiona | plus | STRESS | METAL | MERCURY | MERCURY | BLASTX | 142 | 144 | 98,61 | 92,96 | 142 | CAA77320.1 | mercury resistance transcriptional regulator MerR |
| 13643_plasmid_1 | *Phytobacter diazotrophicus* | PD-PT1 | 1 | blaTEM-1 | contig_2 | 43687 | 44544 | - | broad-spectrum class A beta-lacta | core | AMR | AMR | BETA-LACTAM | BETA-LACTAM | ALLELEX | 286 | 286 | 100 | 100 | 286 | WP_000027057. | broad-spectrum class A beta-lactamase TEM-1 |
| 13643_plasmid_1 | *Phytobacter diazotrophicus* | PD-PT1 | 1 | blaSHV-12 | contig_2 | 54509 | 55366 | - | extended-spectrum class A beta-l | core | AMR | AMR | BETA-LACTAM | CEFIDEROCOL/CEF | ALLELEX | 286 | 286 | 100 | 100 | 286 | WP_002904004. | extended-spectrum class A beta-lactamase SHV-12 |
| 14244_chromosome | *Phytobacter ursingii* | Pu-PT4i | | arsC | contig_1 | 282896 | 283318 | - | glutaredoxin-dependent arsenate | plus | STRESS | METAL | ARSENIC | ARSENATE | BLASTX | 141 | 141 | 100 | 99,29 | 141 | AAB09628.1 | glutaredoxin-dependent arsenate reductase |
| 14244_chromosome | *Phytobacter ursingii* | Pu-PT4i | | arsB | contig_1 | 283334 | 284620 | - | arsenite efflux transporter membr | plus | STRESS | METAL | ARSENIC | ARSENITE | BLASTX | 429 | 429 | 100 | 98,37 | 429 | BAA24823.1 | arsenite efflux transporter membrane subunit ArsB |
| 14244_chromosome | *Phytobacter ursingii* | Pu-PT4i | | arsA | contig_1 | 284672 | 286420 | - | arsenite efflux transporter ATPase | plus | STRESS | METAL | ARSENIC | ARSENITE | BLASTX | 583 | 583 | 100 | 99,14 | 583 | AAB09626.1 | arsenite efflux transporter ATPase subunit ArsA |
| 14244_chromosome | *Phytobacter ursingii* | Pu-PT4i | | arsD | contig_1 | 286441 | 286800 | - | arsenite efflux transporter metallo | plus | STRESS | METAL | ARSENIC | ARSENITE | BLASTX | 120 | 120 | 100 | 98,33 | 120 | AAB09625.1 | arsenite efflux transporter metallochaperone ArsD |
| 14244_chromosome | *Phytobacter ursingii* | Pu-PT4i | | arsR | contig_1 | 286851 | 287201 | - | As(III)-sensing metalloregulatory | plus | STRESS | METAL | ARSENIC | ARSENIC | EXACTX | 117 | 117 | 100 | 100 | 117 | AAB09624.1 | As(III)-sensing metalloregulatory transcriptional repressor ArsR |
| 14244_chromosome | *Phytobacter ursingii* | Pu-PT4i | | hsp20 | contig_1 | 1458117 | 1458683 | + | small heat shock protein sHSP20 | plus | STRESS | HEAT | NA | NA | EXACTX | 189 | 189 | 100 | 100 | 189 | CDY80020.1 | small heat shock protein sHSP20 |
| 14244_chromosome | *Phytobacter ursingii* | Pu-PT4i | | clpK | contig_1 | 1458792 | 1461578 | + | heat shock survival AAA family AT | plus | STRESS | HEAT | NA | NA | BLASTX | 929 | 949 | 97,89 | 99,25 | 929 | ASF80763.1 | heat shock survival AAA family ATPase ClpK |
| 14244_chromosome | *Phytobacter ursingii* | Pu-PT4i | | fieF | contig_1 | 3135509 | 3136381 | + | CDF family cation-efflux transpor | plus | STRESS | METAL | NA | NA | BLASTX | 291 | 300 | 97 | 87,97 | 291 | BAB89353.1 | CDF family cation-efflux transporter FieF |
| 14244_chromosome | *Phytobacter ursingii* | Pu-PT4i | | arsR | contig_1 | 5550536 | 5550886 | + | As(III)-sensing metalloregulatory | plus | STRESS | METAL | ARSENIC | ARSENIC | EXACTX | 117 | 117 | 100 | 100 | 117 | AAB09624.1 | As(III)-sensing metalloregulatory transcriptional repressor ArsR |

| | | | | | | | | | | | | | | | | | | | | | | |
|---|---|---|---|---|---|---|---|---|---|---|---|---|---|---|---|---|---|---|---|---|---|---|
| 14244_chromosome | *Phytobacter ursingii* | Pu-PT4i | | arsD | contig_1 | 5550937 | 5551296 | + | arsenite efflux transporter metallo | plus | STRESS | METAL | ARSENIC | ARSENITE | BLASTX | 120 | 120 | 100 | 98,33 | 120 | AAB09625.1 | arsenite efflux transporter metallochaperone ArsD |
| 14244_chromosome | *Phytobacter ursingii* | Pu-PT4i | | arsA | contig_1 | 5551317 | 5553065 | + | arsenite efflux transporter ATPase | plus | STRESS | METAL | ARSENIC | ARSENITE | BLASTX | 583 | 583 | 100 | 99,14 | 583 | AAB09626.1 | arsenite efflux transporter ATPase subunit ArsA |
| 14244_chromosome | *Phytobacter ursingii* | Pu-PT4i | | arsB | contig_1 | 5553117 | 5554403 | + | arsenite efflux transporter membr | plus | STRESS | METAL | ARSENIC | ARSENITE | BLASTX | 429 | 429 | 100 | 98,37 | 429 | BAA24823.1 | arsenite efflux transporter membrane subunit ArsB |
| 14244_chromosome | *Phytobacter ursingii* | Pu-PT4i | | arsC | contig_1 | 5554419 | 5554841 | + | glutaredoxin-dependent arsenate | plus | STRESS | METAL | ARSENIC | ARSENATE | BLASTX | 141 | 141 | 100 | 99,29 | 141 | AAB09628.1 | glutaredoxin-dependent arsenate reductase |
| 14244_plasmid_AA002 | *Phytobacter ursingii* | Pu-PT4i | 24 | catA1 | contig_4 | 25889 | 26545 | + | type A-1 chloramphenicol O-acet | core | AMR | AMR | PHENICOL | CHLORAMPHENICO | EXACTX | 219 | 219 | 100 | 100 | 219 | WP_000412211. | type A-1 chloramphenicol O-acetyltransferase |
| 14244_plasmid_AA002 | *Phytobacter ursingii* | Pu-PT4i | 24 | msr(E) | contig_4 | 29949 | 31421 | + | ABC-F type ribosomal protection | core | AMR | AMR | MACROLIDE/STREP | AZITHROMYCIN/ER | EXACTX | 491 | 491 | 100 | 100 | 491 | WP_000052512. | ABC-F type ribosomal protection protein Msr(E) |
| 14244_plasmid_AA002 | *Phytobacter ursingii* | Pu-PT4i | 24 | mph(E) | contig_4 | 31480 | 32361 | + | Mph(E) family macrolide 2'-phosp | core | AMR | AMR | MACROLIDE | ERYTHROMYCIN | EXACTX | 294 | 294 | 100 | 100 | 294 | WP_000155092. | Mph(E) family macrolide 2'-phosphotransferase |
| 14244_plasmid_AA002 | *Phytobacter ursingii* | Pu-PT4i | 24 | blaVIM-1 | contig_4 | 34169 | 34966 | + | subclass B1 metallo-beta-lactama | core | AMR | AMR | BETA-LACTAM | CARBAPENEM | ALLELEX | 266 | 266 | 100 | 100 | 266 | WP_013263789. | subclass B1 metallo-beta-lactamase VIM-1 |
| 14244_plasmid_AA002 | *Phytobacter ursingii* | Pu-PT4i | 24 | aac(6')-Ib4 | contig_4 | 35077 | 35628 | + | aminoglycoside N-acetyltransfera | core | AMR | AMR | AMINOGLYCOSIDE | GENTAMICIN | ALLELEX | 184 | 184 | 100 | 100 | 184 | WP_003159191. | aminoglycoside N-acetyltransferase AAC(6')-Ib4 |
| 14244_plasmid_AA002 | *Phytobacter ursingii* | Pu-PT4i | 24 | dfrB1 | contig_4 | 35762 | 35995 | + | trimethoprim-resistant dihydrofola | core | AMR | AMR | TRIMETHOPRIM | TRIMETHOPRIM | EXACTX | 78 | 78 | 100 | 100 | 78 | WP_000442373. | trimethoprim-resistant dihydrofolate reductase DfrB1 |
| 14244_plasmid_AA002 | *Phytobacter ursingii* | Pu-PT4i | 24 | aadA1 | contig_4 | 36112 | 36900 | + | ANT(3'')-Ia family aminoglycoside | core | AMR | AMR | AMINOGLYCOSIDE | STREPTOMYCIN | EXACTX | 263 | 263 | 100 | 100 | 263 | WP_001206317. | ANT(3'')-Ia family aminoglycoside nucleotidyltransferase AadA1 |
| 14244_plasmid_AA002 | *Phytobacter ursingii* | Pu-PT4i | 24 | catB2 | contig_4 | 36956 | 37585 | + | type B-2 chloramphenicol O-acet | core | AMR | AMR | PHENICOL | CHLORAMPHENICO | EXACTX | 210 | 210 | 100 | 100 | 210 | WP_012477387. | type B-2 chloramphenicol O-acetyltransferase CatB2 |
| 14244_plasmid_AA002 | *Phytobacter ursingii* | Pu-PT4i | 24 | qacEdelta1 | contig_4 | 37757 | 38101 | + | quaternary ammonium compound | core | STRESS | BIOCIDE | QUATERNARY AMM | QUATERNARY AMM | ALLELEX | 115 | 115 | 100 | 100 | 115 | WP_000679427. | quaternary ammonium compound efflux SMR transporter QacE de |
| 14244_plasmid_AA002 | *Phytobacter ursingii* | Pu-PT4i | 24 | sul1 | contig_4 | 38098 | 38934 | + | sulfonamide-resistant dihydropter | core | AMR | AMR | SULFONAMIDE | SULFONAMIDE | EXACTX | 279 | 279 | 100 | 100 | 279 | WP_000259031. | sulfonamide-resistant dihydropteroate synthase Sul1 |
| 14244_plasmid_AA831 | *Phytobacter ursingii* | Pu-PT4i | 43 | silA | contig_2 | 557 | 3700 | - | Cu(+)/Ag(+) efflux RND transport | plus | STRESS | METAL | COPPER/SILVER | COPPER/SILVER | BLASTX | 1048 | 1048 | 100 | 99,14 | 1048 | AAD11749.1 | Cu(+)/Ag(+) efflux RND transporter permease subunit SilA |
| 14244_plasmid_AA831 | *Phytobacter ursingii* | Pu-PT4i | 43 | silB | contig_2 | 3714 | 5003 | - | Cu(+)/Ag(+) efflux RND transport | plus | STRESS | METAL | COPPER/SILVER | COPPER/SILVER | BLASTX | 430 | 430 | 100 | 96,05 | 430 | AAD11748.1 | Cu(+)/Ag(+) efflux RND transporter periplasmic adaptor subunit Si |
| 14244_plasmid_AA831 | *Phytobacter ursingii* | Pu-PT4i | 43 | silF | contig_2 | 5120 | 5470 | - | Cu(+)/Ag(+) efflux RND transport | plus | STRESS | METAL | COPPER/SILVER | COPPER/SILVER | BLASTX | 117 | 117 | 100 | 96,58 | 117 | KGL71342.1 | Cu(+)/Ag(+) efflux RND transporter periplasmic metallochaperone |
| 14244_plasmid_AA831 | *Phytobacter ursingii* | Pu-PT4i | 43 | silC | contig_2 | 5503 | 6885 | - | Cu(+)/Ag(+) efflux RND transport | plus | STRESS | METAL | COPPER/SILVER | COPPER/SILVER | BLASTX | 461 | 461 | 100 | 96,96 | 461 | SPD-PT96884.1 | Cu(+)/Ag(+) efflux RND transporter outer membrane channel SilC |
| 14244_plasmid_AA831 | *Phytobacter ursingii* | Pu-PT4i | 43 | silR | contig_2 | 7074 | 7751 | + | copper/silver response regulator | plus | STRESS | METAL | COPPER/SILVER | COPPER/SILVER | BLASTX | 226 | 226 | 100 | 97,79 | 226 | SPD-PT96883.1 | copper/silver response regulator transcription factor SilR |
| 14244_plasmid_AA831 | *Phytobacter ursingii* | Pu-PT4i | 43 | silS | contig_2 | 7747 | 9201 | + | copper/silver sensor histidine kina | plus | STRESS | METAL | COPPER/SILVER | COPPER/SILVER | BLASTX | 485 | 491 | 98,78 | 98,14 | 485 | SPD-PT96882.1 | copper/silver sensor histidine kinase SilS |
| 14244_plasmid_AA831 | *Phytobacter ursingii* | Pu-PT4i | 43 | merR | contig_2 | 51865 | 52290 | - | mercury resistance transcriptiona | plus | STRESS | METAL | MERCURY | MERCURY | BLASTX | 142 | 144 | 98,61 | 92,96 | 142 | CAA77320.1 | mercury resistance transcriptional regulator MerR |
| 14244_plasmid_AA831 | *Phytobacter ursingii* | Pu-PT4i | 43 | merT | contig_2 | 52395 | 52739 | + | mercuric transport protein MerT | plus | STRESS | METAL | MERCURY | MERCURY | BLASTX | 115 | 116 | 99,14 | 99,13 | 115 | CAA70196.1 | mercuric transport protein MerT |
| 14244_plasmid_AA831 | *Phytobacter ursingii* | Pu-PT4i | 43 | merA | contig_2 | 53525 | 55207 | + | mercury(II) reductase | plus | STRESS | METAL | MERCURY | MERCURY | BLASTX | 561 | 561 | 100 | 93,23 | 561 | ACU65296.1 | mercury(II) reductase |
| 14244_plasmid_AA831 | *Phytobacter ursingii* | Pu-PT4i | 43 | merD | contig_2 | 55228 | 55590 | + | mercury resistance co-regulator M | plus | STRESS | METAL | MERCURY | MERCURY | BLASTX | 121 | 121 | 100 | 90,08 | 121 | AAC38221.1 | mercury resistance co-regulator MerD |
| 14244_plasmid_AA831 | *Phytobacter ursingii* | Pu-PT4i | 43 | merE | contig_2 | 55590 | 55823 | + | broad-spectrum mercury transpor | plus | STRESS | METAL | MERCURY | MERCURY | BLASTX | 78 | 78 | 100 | 96,15 | 78 | AAC38236.1 | broad-spectrum mercury transporter MerE |
| 14244_plasmid_AA831 | *Phytobacter ursingii* | Pu-PT4i | 43 | arsR | contig_2 | 73021 | 73371 | + | As(III)-sensing metalloregulatory | plus | STRESS | METAL | ARSENIC | ARSENIC | EXACTX | 117 | 117 | 100 | 100 | 117 | AAB09624.1 | As(III)-sensing metalloregulatory transcriptional repressor ArsR |
| 14244_plasmid_AA831 | *Phytobacter ursingii* | Pu-PT4i | 43 | arsD | contig_2 | 73422 | 73781 | + | arsenite efflux transporter metallo | plus | STRESS | METAL | ARSENIC | ARSENITE | BLASTX | 120 | 120 | 100 | 98,33 | 120 | AAB09625.1 | arsenite efflux transporter metallochaperone ArsD |
| 14244_plasmid_AA831 | *Phytobacter ursingii* | Pu-PT4i | 43 | arsA | contig_2 | 73802 | 75550 | + | arsenite efflux transporter ATPase | plus | STRESS | METAL | ARSENIC | ARSENITE | BLASTX | 583 | 583 | 100 | 99,14 | 583 | AAB09626.1 | arsenite efflux transporter ATPase subunit ArsA |
| 14244_plasmid_AA831 | *Phytobacter ursingii* | Pu-PT4i | 43 | arsB | contig_2 | 75602 | 76888 | + | arsenite efflux transporter membr | plus | STRESS | METAL | ARSENIC | ARSENITE | BLASTX | 429 | 429 | 100 | 98,37 | 429 | BAA24823.1 | arsenite efflux transporter membrane subunit ArsB |
| 14244_plasmid_AA831 | *Phytobacter ursingii* | Pu-PT4i | 43 | arsC | contig_2 | 76904 | 77326 | + | glutaredoxin-dependent arsenate | plus | STRESS | METAL | ARSENIC | ARSENATE | BLASTX | 141 | 141 | 100 | 99,29 | 141 | AAB09628.1 | glutaredoxin-dependent arsenate reductase |
| 14244_plasmid_AA831 | *Phytobacter ursingii* | Pu-PT4i | 43 | pcoS | contig_2 | 112118 | 113515 | - | copper resistance membrane spa | plus | STRESS | METAL | COPPER | COPPER | BLASTX | 466 | 466 | 100 | 98,71 | 466 | CAA58530.1 | copper resistance membrane spanning protein PcoS |
| 14244_plasmid_AA831 | *Phytobacter ursingii* | Pu-PT4i | 43 | pcoR | contig_2 | 113515 | 114192 | - | copper response regulator transc | plus | STRESS | METAL | COPPER | COPPER | EXACTX | 226 | 226 | 100 | 100 | 226 | CAA58529.1 | copper response regulator transcription factor PcoR |
| 14244_plasmid_AA831 | *Phytobacter ursingii* | Pu-PT4i | 43 | pcoD | contig_2 | 114250 | 115176 | - | copper resistance inner membran | plus | STRESS | METAL | COPPER | COPPER | EXACTX | 309 | 309 | 100 | 100 | 309 | CAA58528.1 | copper resistance inner membrane protein PcoD |
| 14244_plasmid_AA831 | *Phytobacter ursingii* | Pu-PT4i | 43 | pcoC | contig_2 | 115184 | 115561 | - | copper resistance system metallo | plus | STRESS | METAL | COPPER | COPPER | EXACTX | 126 | 126 | 100 | 100 | 126 | CAA58527.1 | copper resistance system metallochaperone PcoC |
| 14244_plasmid_AA831 | *Phytobacter ursingii* | Pu-PT4i | 43 | pcoB | contig_2 | 115604 | 116491 | - | copper-binding protein PcoB | plus | STRESS | METAL | COPPER | COPPER | BLASTX | 296 | 296 | 100 | 99,66 | 296 | CAA58526.1 | copper-binding protein PcoB |
| 14244_plasmid_AA831 | *Phytobacter ursingii* | Pu-PT4i | 43 | pcoA | contig_2 | 116500 | 118314 | - | multicopper oxidase PcoA | plus | STRESS | METAL | COPPER | COPPER | EXACTX | 605 | 605 | 100 | 100 | 605 | CAA58525.1 | multicopper oxidase PcoA |
| 14244_plasmid_AA831 | *Phytobacter ursingii* | Pu-PT4i | 43 | silP | contig_2 | 120299 | 122767 | - | Ag(+)-translocating P-type ATPas | plus | STRESS | METAL | SILVER | SILVER | BLASTX | 823 | 824 | 100 | 98,54 | 824 | AAD11750.1 | Ag(+)-translocating P-type ATPase SilP |
| 1433_chromosome | *Phytobacter ursingii* | Pu-PT4f | | clpK | S155264_KC:i:646440 | 4082 | 6868 | - | heat shock survival AAA family AT | plus | STRESS | HEAT | NA | NA | BLASTX | 929 | 949 | 97,89 | 99,25 | 929 | ASF80763.1 | heat shock survival AAA family ATPase ClpK |
| 1433_chromosome | *Phytobacter ursingii* | Pu-PT4f | | hsp20 | S155264_KC:i:646440 | 6977 | 7543 | - | small heat shock protein sHSP20 | plus | STRESS | HEAT | NA | NA | EXACTX | 189 | 189 | 100 | 100 | 189 | CDY80020.1 | small heat shock protein sHSP20 |
| 1433_chromosome | *Phytobacter ursingii* | Pu-PT4f | | fieF | S175595_KC:i:9498268 | 69211 | 70083 | + | CDF family cation-efflux transpor | plus | STRESS | METAL | NA | NA | BLASTX | 291 | 300 | 97 | 87,97 | 291 | BAB89353.1 | CDF family cation-efflux transporter FieF |
| 1433_chromosome | *Phytobacter ursingii* | Pu-PT4f | | arsC | S201731_KC:i:1740473 | 4210 | 4632 | - | glutaredoxin-dependent arsenate | plus | STRESS | METAL | ARSENIC | ARSENATE | BLASTX | 141 | 141 | 100 | 99,29 | 141 | AAB09628.1 | glutaredoxin-dependent arsenate reductase |
| 1433_chromosome | *Phytobacter ursingii* | Pu-PT4f | | arsB | S201731_KC:i:1740473 | 4648 | 5934 | - | arsenite efflux transporter membr | plus | STRESS | METAL | ARSENIC | ARSENITE | BLASTX | 429 | 429 | 100 | 98,37 | 429 | BAA24823.1 | arsenite efflux transporter membrane subunit ArsB |
| 1433_chromosome | *Phytobacter ursingii* | Pu-PT4f | | arsA | S201731_KC:i:1740473 | 5986 | 7734 | - | arsenite efflux transporter ATPase | plus | STRESS | METAL | ARSENIC | ARSENITE | BLASTX | 583 | 583 | 100 | 99,14 | 583 | AAB09626.1 | arsenite efflux transporter ATPase subunit ArsA |
| 1433_chromosome | *Phytobacter ursingii* | Pu-PT4f | | arsD | S201731_KC:i:1740473 | 7755 | 8114 | - | arsenite efflux transporter metallo | plus | STRESS | METAL | ARSENIC | ARSENITE | BLASTX | 120 | 120 | 100 | 98,33 | 120 | AAB09625.1 | arsenite efflux transporter metallochaperone ArsD |
| 1433_chromosome | *Phytobacter ursingii* | Pu-PT4f | | arsR | S201731_KC:i:1740473 | 8165 | 8515 | - | As(III)-sensing metalloregulatory | plus | STRESS | METAL | ARSENIC | ARSENIC | EXACTX | 117 | 117 | 100 | 100 | 117 | AAB09624.1 | As(III)-sensing metalloregulatory transcriptional repressor ArsR |
| 1433_plasmid_0 | *Phytobacter ursingii* | Pu-PT4f | 25 | pcoS | S129239_KC:i:2172876 | 4541 | 5938 | - | copper resistance membrane spa | plus | STRESS | METAL | COPPER | COPPER | BLASTX | 466 | 466 | 100 | 98,71 | 466 | CAA58530.1 | copper resistance membrane spanning protein PcoS |
| 1433_plasmid_0 | *Phytobacter ursingii* | Pu-PT4f | 25 | pcoR | S129239_KC:i:2172876 | 5938 | 6615 | - | copper response regulator transc | plus | STRESS | METAL | COPPER | COPPER | EXACTX | 226 | 226 | 100 | 100 | 226 | CAA58529.1 | copper response regulator transcription factor PcoR |
| 1433_plasmid_0 | *Phytobacter ursingii* | Pu-PT4f | 25 | pcoD | S129239_KC:i:2172876 | 6673 | 7599 | - | copper resistance inner membran | plus | STRESS | METAL | COPPER | COPPER | EXACTX | 309 | 309 | 100 | 100 | 309 | CAA58528.1 | copper resistance inner membrane protein PcoD |
| 1433_plasmid_0 | *Phytobacter ursingii* | Pu-PT4f | 25 | pcoC | S129239_KC:i:2172876 | 7607 | 7984 | - | copper resistance system metallo | plus | STRESS | METAL | COPPER | COPPER | EXACTX | 126 | 126 | 100 | 100 | 126 | CAA58527.1 | copper resistance system metallochaperone PcoC |
| 1433_plasmid_0 | *Phytobacter ursingii* | Pu-PT4f | 25 | pcoB | S129239_KC:i:2172876 | 8027 | 8914 | - | copper-binding protein PcoB | plus | STRESS | METAL | COPPER | COPPER | BLASTX | 296 | 296 | 100 | 99,66 | 296 | CAA58526.1 | copper-binding protein PcoB |
| 1433_plasmid_0 | *Phytobacter ursingii* | Pu-PT4f | 25 | pcoA | S129239_KC:i:2172876 | 8923 | 10737 | - | multicopper oxidase PcoA | plus | STRESS | METAL | COPPER | COPPER | EXACTX | 605 | 605 | 100 | 100 | 605 | CAA58525.1 | multicopper oxidase PcoA |
| 1433_plasmid_0 | *Phytobacter ursingii* | Pu-PT4f | 25 | silP | S129239_KC:i:2172876 | 12722 | 15190 | - | Ag(+)-translocating P-type ATPas | plus | STRESS | METAL | SILVER | SILVER | BLASTX | 823 | 824 | 100 | 98,54 | 824 | AAD11750.1 | Ag(+)-translocating P-type ATPase SilP |
| 1433_plasmid_0 | *Phytobacter ursingii* | Pu-PT4f | 25 | silA | S129239_KC:i:2172876 | 15818 | 18961 | - | Cu(+)/Ag(+) efflux RND transport | plus | STRESS | METAL | COPPER/SILVER | COPPER/SILVER | BLASTX | 1048 | 1048 | 100 | 99,14 | 1048 | AAD11749.1 | Cu(+)/Ag(+) efflux RND transporter permease subunit SilA |
| 1433_plasmid_0 | *Phytobacter ursingii* | Pu-PT4f | 25 | silB | S129239_KC:i:2172876 | 18975 | 20264 | - | Cu(+)/Ag(+) efflux RND transport | plus | STRESS | METAL | COPPER/SILVER | COPPER/SILVER | BLASTX | 430 | 430 | 100 | 96,05 | 430 | AAD11748.1 | Cu(+)/Ag(+) efflux RND transporter periplasmic adaptor subunit Si |
| 1433_plasmid_0 | *Phytobacter ursingii* | Pu-PT4f | 25 | silF | S129239_KC:i:2172876 | 20381 | 20731 | - | Cu(+)/Ag(+) efflux RND transport | plus | STRESS | METAL | COPPER/SILVER | COPPER/SILVER | BLASTX | 117 | 117 | 100 | 96,58 | 117 | KGL71342.1 | Cu(+)/Ag(+) efflux RND transporter periplasmic metallochaperone |
| 1433_plasmid_0 | *Phytobacter ursingii* | Pu-PT4f | 25 | silC | S129239_KC:i:2172876 | 20764 | 22146 | - | Cu(+)/Ag(+) efflux RND transport | plus | STRESS | METAL | COPPER/SILVER | COPPER/SILVER | BLASTX | 461 | 461 | 100 | 96,96 | 461 | SPD-PT96884.1 | Cu(+)/Ag(+) efflux RND transporter outer membrane channel SilC |
| 1433_plasmid_0 | *Phytobacter ursingii* | Pu-PT4f | 25 | silR | S129239_KC:i:2172876 | 22335 | 23012 | + | copper/silver response regulator | plus | STRESS | METAL | COPPER/SILVER | COPPER/SILVER | BLASTX | 226 | 226 | 100 | 97,79 | 226 | SPD-PT96883.1 | copper/silver response regulator transcription factor SilR |
| 1433_plasmid_0 | *Phytobacter ursingii* | Pu-PT4f | 25 | silS | S129239_KC:i:2172876 | 23008 | 24462 | + | copper/silver sensor histidine kina | plus | STRESS | METAL | COPPER/SILVER | COPPER/SILVER | BLASTX | 485 | 491 | 98,78 | 98,14 | 485 | SPD-PT96882.1 | copper/silver sensor histidine kinase SilS |
| 1433_plasmid_1 | *Phytobacter ursingii* | Pu-PT4f | 26 | merR | S346434_KC:i:1210594 | 353 | 778 | - | mercury resistance transcriptiona | plus | STRESS | METAL | MERCURY | MERCURY | BLASTX | 142 | 144 | 98,61 | 92,96 | 142 | CAA77320.1 | mercury resistance transcriptional regulator MerR |
| 1433_plasmid_1 | *Phytobacter ursingii* | Pu-PT4f | 26 | merT | S346434_KC:i:1210594 | 883 | 1227 | + | mercuric transport protein MerT | plus | STRESS | METAL | MERCURY | MERCURY | BLASTX | 115 | 116 | 99,14 | 99,13 | 115 | CAA70196.1 | mercuric transport protein MerT |
| 1433_plasmid_1 | *Phytobacter ursingii* | Pu-PT4f | 26 | merA | S346434_KC:i:1210594 | 2013 | 3695 | + | mercury(II) reductase | plus | STRESS | METAL | MERCURY | MERCURY | BLASTX | 561 | 561 | 100 | 93,23 | 561 | ACU65296.1 | mercury(II) reductase |
| 1433_plasmid_1 | *Phytobacter ursingii* | Pu-PT4f | 26 | merD | S346434_KC:i:1210594 | 3716 | 4078 | + | mercury resistance co-regulator M | plus | STRESS | METAL | MERCURY | MERCURY | BLASTX | 121 | 121 | 100 | 90,08 | 121 | AAC38221.1 | mercury resistance co-regulator MerD |
| 1433_plasmid_1 | *Phytobacter ursingii* | Pu-PT4f | 26 | merE | S346434_KC:i:1210594 | 4078 | 4311 | + | broad-spectrum mercury transpor | plus | STRESS | METAL | MERCURY | MERCURY | BLASTX | 78 | 78 | 100 | 96,15 | 78 | AAC38236.1 | broad-spectrum mercury transporter MerE |
| 1433_plasmid_2 | *Phytobacter ursingii* | Pu-PT4f | 27 | ant(2'')-Ia | S470007_KC:i:2742389 | 19110 | 19640 | + | aminoglycoside nucleotidyltransfe | core | AMR | AMR | AMINOGLYCOSIDE | GENTAMICIN/KANA | EXACTX | 177 | 177 | 100 | 100 | 177 | WP_000381802. | aminoglycoside nucleotidyltransferase ANT(2'')-Ia |
| 1433_plasmid_2 | *Phytobacter ursingii* | Pu-PT4f | 27 | aphA16 | S470007_KC:i:2742389 | 19723 | 20508 | + | APH(3') family aminoglycoside O | core | AMR | AMR | AMINOGLYCOSIDE | AMIKACIN/KANAMY | EXACTX | 262 | 262 | 100 | 100 | 262 | WP_004206941. | APH(3') family aminoglycoside O-phosphotransferase AphA16 |
| 1433_plasmid_2 | *Phytobacter ursingii* | Pu-PT4f | 27 | blaOXA-2 | S470007_KC:i:2742389 | 20647 | 21471 | + | oxacillin-hydrolyzing class D beta | core | AMR | AMR | BETA-LACTAM | BETA-LACTAM | ALLELEX | 275 | 275 | 100 | 100 | 275 | WP_001007673. | oxacillin-hydrolyzing class D beta-lactamase OXA-2 |
| 1433_plasmid_2 | *Phytobacter ursingii* | Pu-PT4f | 27 | aac(6')-Ib | S470007_KC:i:2742389 | 21526 | 22077 | + | AAC(6')-Ib family aminoglycoside | core | AMR | AMR | AMINOGLYCOSIDE | AMIKACIN/KANAMY | BLASTX | 184 | 184 | 100 | 99,46 | 184 | WP_063978482. | AAC(6')-Ib family aminoglycoside 6'-N-acetyltransferase |
| 1433_plasmid_2 | *Phytobacter ursingii* | Pu-PT4f | 27 | aac(3)-Ic | S470007_KC:i:2742389 | 22160 | 22627 | + | aminoglycoside N-acetyltransfera | core | AMR | AMR | AMINOGLYCOSIDE | GENTAMICIN | EXACTX | 156 | 156 | 100 | 100 | 156 | WP_034006142. | aminoglycoside N-acetyltransferase AAC(3)-Ic |
| 1433_plasmid_2 | *Phytobacter ursingii* | Pu-PT4f | 27 | qacEdelta1 | S470007_KC:i:2742389 | 23170 | 23514 | + | quaternary ammonium compound | core | STRESS | BIOCIDE | QUATERNARY AMM | QUATERNARY AMM | ALLELEX | 115 | 115 | 100 | 100 | 115 | WP_000679427. | quaternary ammonium compound efflux SMR transporter QacE de |
| 1433_plasmid_2 | *Phytobacter ursingii* | Pu-PT4f | 27 | sul1 | S470007_KC:i:2742389 | 23511 | 24347 | + | sulfonamide-resistant dihydropter | core | AMR | AMR | SULFONAMIDE | SULFONAMIDE | EXACTX | 279 | 279 | 100 | 100 | 279 | WP_000259031. | sulfonamide-resistant dihydropteroate synthase Sul1 |
| 1433_plasmid_2 | *Phytobacter ursingii* | Pu-PT4f | 27 | blaTEM-1 | S470007_KC:i:2742389 | 32817 | 33674 | - | broad-spectrum class A beta-lacta | core | AMR | AMR | BETA-LACTAM | BETA-LACTAM | ALLELEX | 286 | 286 | 100 | 100 | 286 | WP_000027057. | broad-spectrum class A beta-lactamase TEM-1 |
| 14986_chromosome | *Phytobacter diazotrophicus* | PD-PT1 | | silS | S25894_KC:i:3000608 | 5103 | 6572 | - | copper/silver sensor histidine kina | plus | STRESS | METAL | COPPER/SILVER | COPPER/SILVER | BLASTX | 490 | 491 | 99,8 | 98,78 | 490 | SPD-PT96882.1 | copper/silver sensor histidine kinase SilS |
| 14986_chromosome | *Phytobacter diazotrophicus* | PD-PT1 | | silR | S25894_KC:i:3000608 | 6568 | 7245 | - | copper/silver response regulator | plus | STRESS | METAL | COPPER/SILVER | COPPER/SILVER | BLASTX | 226 | 226 | 100 | 97,79 | 226 | SPD-PT96883.1 | copper/silver response regulator transcription factor SilR |
| 14986_chromosome | *Phytobacter diazotrophicus* | PD-PT1 | | silC | S25894_KC:i:3000608 | 7435 | 8817 | + | Cu(+)/Ag(+) efflux RND transport | plus | STRESS | METAL | COPPER/SILVER | COPPER/SILVER | BLASTX | 461 | 461 | 100 | 96,96 | 461 | SPD-PT96884.1 | Cu(+)/Ag(+) efflux RND transporter outer membrane channel SilC |
| 14986_chromosome | *Phytobacter diazotrophicus* | PD-PT1 | | silF | S25894_KC:i:3000608 | 8850 | 9200 | + | Cu(+)/Ag(+) efflux RND transport | plus | STRESS | METAL | COPPER/SILVER | COPPER/SILVER | BLASTX | 117 | 117 | 100 | 96,58 | 117 | KGL71342.1 | Cu(+)/Ag(+) efflux RND transporter periplasmic metallochaperone |
| 14986_chromosome | *Phytobacter diazotrophicus* | PD-PT1 | | silB | S25894_KC:i:3000608 | 9317 | 10606 | + | Cu(+)/Ag(+) efflux RND transport | plus | STRESS | METAL | COPPER/SILVER | COPPER/SILVER | BLASTX | 430 | 430 | 100 | 96,28 | 430 | AAD11748.1 | Cu(+)/Ag(+) efflux RND transporter periplasmic adaptor subunit Si |
| 14986_chromosome | *Phytobacter diazotrophicus* | PD-PT1 | | silA | S25894_KC:i:3000608 | 10620 | 13763 | + | Cu(+)/Ag(+) efflux RND transport | plus | STRESS | METAL | COPPER/SILVER | COPPER/SILVER | BLASTX | 1048 | 1048 | 100 | 99,33 | 1048 | AAD11749.1 | Cu(+)/Ag(+) efflux RND transporter permease subunit SilA |
| 14986_chromosome | *Phytobacter diazotrophicus* | PD-PT1 | | silP | S25894_KC:i:3000608 | 14391 | 16859 | + | Ag(+)-translocating P-type ATPas | plus | STRESS | METAL | SILVER | SILVER | BLASTX | 823 | 824 | 100 | 98,3 | 824 | AAD11750.1 | Ag(+)-translocating P-type ATPase SilP |
| 14986_chromosome | *Phytobacter diazotrophicus* | PD-PT1 | | pcoA | S25894_KC:i:3000608 | 18844 | 20658 | + | multicopper oxidase PcoA | plus | STRESS | METAL | COPPER | COPPER | EXACTX | 605 | 605 | 100 | 100 | 605 | CAA58525.1 | multicopper oxidase PcoA |
| 14986_chromosome | *Phytobacter diazotrophicus* | PD-PT1 | | pcoB | S25894_KC:i:3000608 | 20667 | 21554 | + | copper-binding protein PcoB | plus | STRESS | METAL | COPPER | COPPER | EXACTX | 296 | 296 | 100 | 100 | 296 | CAA58526.1 | copper-binding protein PcoB |
| 14986_chromosome | *Phytobacter diazotrophicus* | PD-PT1 | | pcoC | S25894_KC:i:3000608 | 21597 | 21974 | + | copper resistance system metallo | plus | STRESS | METAL | COPPER | COPPER | EXACTX | 126 | 126 | 100 | 100 | 126 | CAA58527.1 | copper resistance system metallochaperone PcoC |
| 14986_chromosome | *Phytobacter diazotrophicus* | PD-PT1 | | pcoD | S25894_KC:i:3000608 | 21982 | 22908 | + | copper resistance inner membran | plus | STRESS | METAL | COPPER | COPPER | BLASTX | 309 | 309 | 100 | 99,68 | 309 | CAA58528.1 | copper resistance inner membrane protein PcoD |
| 14986_chromosome | *Phytobacter diazotrophicus* | PD-PT1 | | pcoR | S25894_KC:i:3000608 | 22966 | 23643 | + | copper response regulator transc | plus | STRESS | METAL | COPPER | COPPER | BLASTX | 226 | 226 | 100 | 99,56 | 226 | CAA58529.1 | copper response regulator transcription factor PcoR |
| 14986_chromosome | *Phytobacter diazotrophicus* | PD-PT1 | | pcoS | S25894_KC:i:3000608 | 23643 | 25040 | + | copper resistance membrane spa | plus | STRESS | METAL | COPPER | COPPER | BLASTX | 466 | 466 | 100 | 98,71 | 466 | CAA58530.1 | copper resistance membrane spanning protein PcoS |
| 14986_chromosome | *Phytobacter diazotrophicus* | PD-PT1 | | fieF | S38421_KC:i:30173983 | 61242 | 62117 | + | CDF family cation-efflux transpor | plus | STRESS | METAL | NA | NA | BLASTX | 292 | 300 | 97,33 | 88,36 | 292 | BAE77395.1 | CDF family cation-efflux transporter FieF |
| 14986_chromosome | *Phytobacter diazotrophicus* | PD-PT1 | | oqxA | S38744_KC:i:1867664 | 6306 | 7478 | + | multidrug efflux RND transporter | core | AMR | AMR | PHENICOL/QUINOLO | PHENICOL/QUINOL | BLASTX | 391 | 391 | 100 | 90,54 | 391 | WP_002914189. | multidrug efflux RND transporter periplasmic adaptor subunit OqxA |
| 14986_chromosome | *Phytobacter diazotrophicus* | PD-PT1 | | oqxB | S38744_KC:i:1867664 | 7505 | 10654 | + | multidrug efflux RND transporter | core | AMR | AMR | PHENICOL/QUINOLO | PHENICOL/QUINOL | BLASTX | 1050 | 1050 | 100 | 97,05 | 1050 | WP_004174783. | multidrug efflux RND transporter permease subunit OqxB5 |
| 14986_chromosome | *Phytobacter diazotrophicus* | PD-PT1 | | arsC | S38830_KC:i:10713652 | 41372 | 41794 | + | glutaredoxin-dependent arsenate | plus | STRESS | METAL | ARSENIC | ARSENATE | BLASTX | 141 | 141 | 100 | 92,2 | 141 | BAA24824.1 | glutaredoxin-dependent arsenate reductase |
| 14986_plasmid_0 | *Phytobacter diazotrophicus* | PD-PT1 | 1 | qnrB4 | S27174_KC:i:4217905 | 8774 | 9415 | - | quinolone resistance pentapeptid | core | AMR | AMR | QUINOLONE | QUINOLONE | ALLELEX | 214 | 214 | 100 | 100 | 214 | WP_017900990. | quinolone resistance pentapeptide repeat protein QnrB4 |
| 14986_plasmid_0 | *Phytobacter diazotrophicus* | PD-PT1 | 1 | blaDHA-7 | S27174_KC:i:4217905 | 13542 | 14678 | - | extended-spectrum class C beta- | core | AMR | AMR | BETA-LACTAM | CEPHALOSPORIN | ALLELEX | 379 | 379 | 100 | 100 | 379 | WP_058648119. | extended-spectrum class C beta-lactamase DHA-7 |
| 14986_plasmid_0 | *Phytobacter diazotrophicus* | PD-PT1 | 1 | qacE | S29218_KC:i:628197 | 2 | 274 | + | quaternary ammonium compound | core | STRESS | BIOCIDE | QUATERNARY AMM | QUATERNARY AMM | PARTIAL_CO | 91 | 115 | 79,13 | 100 | 91 | WP_000679427. | quaternary ammonium compound efflux SMR transporter QacE de |

| | | | | | | | | | | | | | | | | | | | | | | |
|---|---|---|---|---|---|---|---|---|---|---|---|---|---|---|---|---|---|---|---|---|---|---|
| 14986_plasmid_0 | *Phytobacter diazotrophicus* | PD-PT1 | 1 | sul1 | S29218_KC:i:628197 | 271 | 1107 | + | sulfonamide-resistant dihydropter | core | AMR | AMR | SULFONAMIDE | SULFONAMIDE | EXACTX | 279 | 279 | 100 | 100 | 279 | WP_000259031. | sulfonamide-resistant dihydropteroate synthase Sul1 |
| 14986_plasmid_0 | *Phytobacter diazotrophicus* | PD-PT1 | 1 | blaSHV-12 | S33390_KC:i:1336239 | 3607 | 4464 | - | extended-spectrum class A beta-l | core | AMR | AMR | BETA-LACTAM | CEFIDEROCOL/CEF | ALLELEX | 286 | 286 | 100 | 100 | 286 | WP_002904004. | extended-spectrum class A beta-lactamase SHV-12 |
| 14986_plasmid_0 | *Phytobacter diazotrophicus* | PD-PT1 | 1 | merE | S37811_KC:i:6078793 | 4388 | 4621 | - | broad-spectrum mercury transpor | plus | STRESS | METAL | MERCURY | MERCURY | BLASTX | 78 | 78 | 100 | 96,15 | 78 | AAC38236.1 | broad-spectrum mercury transporter MerE |
| 14986_plasmid_0 | *Phytobacter diazotrophicus* | PD-PT1 | 1 | merD | S37811_KC:i:6078793 | 4621 | 4983 | - | mercury resistance co-regulator M | plus | STRESS | METAL | MERCURY | MERCURY | BLASTX | 121 | 121 | 100 | 90,08 | 121 | AAC38221.1 | mercury resistance co-regulator MerD |
| 14986_plasmid_0 | *Phytobacter diazotrophicus* | PD-PT1 | 1 | merA | S37811_KC:i:6078793 | 5004 | 6686 | - | mercury(II) reductase | plus | STRESS | METAL | MERCURY | MERCURY | BLASTX | 561 | 561 | 100 | 93,05 | 561 | ACU65296.1 | mercury(II) reductase |
| 14986_plasmid_0 | *Phytobacter diazotrophicus* | PD-PT1 | 1 | merT | S37811_KC:i:6078793 | 7472 | 7816 | - | mercuric transport protein MerT | plus | STRESS | METAL | MERCURY | MERCURY | BLASTX | 115 | 116 | 99,14 | 99,13 | 115 | CAA70196.1 | mercuric transport protein MerT |
| 14986_plasmid_0 | *Phytobacter diazotrophicus* | PD-PT1 | 1 | merR | S37811_KC:i:6078793 | 7906 | 8331 | + | mercury resistance transcriptiona | plus | STRESS | METAL | MERCURY | MERCURY | BLASTX | 142 | 144 | 98,61 | 92,96 | 142 | CAA77320.1 | mercury resistance transcriptional regulator MerR |
| 14986_plasmid_0 | *Phytobacter diazotrophicus* | PD-PT1 | 1 | blaTEM-1 | S37811_KC:i:6078793 | 14930 | 15787 | - | broad-spectrum class A beta-lacta | core | AMR | AMR | BETA-LACTAM | BETA-LACTAM | ALLELEX | 286 | 286 | 100 | 100 | 286 | WP_000027057. | broad-spectrum class A beta-lactamase TEM-1 |
| 14986_plasmid_0 | *Phytobacter diazotrophicus* | PD-PT1 | 1 | aac(6')-IIc | S38415_KC:i:2351165 | 1992 | 2570 | + | aminoglycoside N-acetyltransfera | core | AMR | AMR | AMINOGLYCOSIDE | GENTAMICIN/KANA | EXACTX | 193 | 193 | 100 | 100 | 193 | WP_012695484. | aminoglycoside N-acetyltransferase AAC(6')-IIc |
| 14986_plasmid_0 | *Phytobacter diazotrophicus* | PD-PT1 | 1 | aac(3)-IIg | S38415_KC:i:2351165 | 4658 | 5464 | + | aminoglycoside N-acetyltransfera | core | AMR | AMR | AMINOGLYCOSIDE | GENTAMICIN | EXACTX | 269 | 269 | 100 | 100 | 269 | WP_012695485. | aminoglycoside N-acetyltransferase AAC(3)-IIg |
| 14986_plasmid_0 | *Phytobacter diazotrophicus* | PD-PT1 | 1 | arr | S38415_KC:i:2351165 | 5595 | 6005 | + | NAD(+)--rifampin ADP-ribosyltran | core | AMR | AMR | RIFAMYCIN | RIFAMYCIN | EXACTX | 137 | 137 | 100 | 100 | 137 | WP_012695486. | NAD(+)--rifampin ADP-ribosyltransferase |
| 14986_plasmid_0 | *Phytobacter diazotrophicus* | PD-PT1 | 1 | ere(A) | S38415_KC:i:2351165 | 6889 | 7926 | + | EreA family erythromycin esteras | core | AMR | AMR | MACROLIDE | ERYTHROMYCIN | PARTIALX | 346 | 408 | 84,8 | 100 | 346 | WP_021566672. | EreA family erythromycin esterase |
| 15009_chromosome | *Phytobacter ursingii* | Pu-PT2 | | arsR | contig_1 | 2368159 | 2368506 | + | As(III)-sensing metalloregulatory | plus | STRESS | METAL | ARSENIC | ARSENIC | BLASTX | 116 | 116 | 100 | 88,79 | 116 | AET17094.1 | As(III)-sensing metalloregulatory transcriptional repressor ArsR |
| 15009_chromosome | *Phytobacter ursingii* | Pu-PT2 | | arsD | contig_1 | 2368557 | 2368916 | + | arsenite efflux transporter metallo | plus | STRESS | METAL | ARSENIC | ARSENITE | BLASTX | 120 | 120 | 100 | 91,67 | 120 | AAB09625.1 | arsenite efflux transporter metallochaperone ArsD |
| 15009_chromosome | *Phytobacter ursingii* | Pu-PT2 | | arsA | contig_1 | 2368937 | 2370682 | + | arsenite efflux transporter ATPase | plus | STRESS | METAL | ARSENIC | ARSENITE | BLASTX | 582 | 583 | 99,83 | 93,99 | 582 | BAA24822.1 | arsenite efflux transporter ATPase subunit ArsA |
| 15009_chromosome | *Phytobacter ursingii* | Pu-PT2 | | arsB | contig_1 | 2370736 | 2372022 | + | arsenite efflux transporter membr | plus | STRESS | METAL | ARSENIC | ARSENITE | BLASTX | 429 | 429 | 100 | 96,27 | 429 | BAA24823.1 | arsenite efflux transporter membrane subunit ArsB |
| 15009_chromosome | *Phytobacter ursingii* | Pu-PT2 | | arsC | contig_1 | 2372038 | 2372460 | + | glutaredoxin-dependent arsenate | plus | STRESS | METAL | ARSENIC | ARSENATE | BLASTX | 141 | 141 | 100 | 95,04 | 141 | BAA24824.1 | glutaredoxin-dependent arsenate reductase |
| 15009_chromosome | *Phytobacter ursingii* | Pu-PT2 | | oqxB | contig_1 | 2399807 | 2402956 | - | multidrug efflux RND transporter | core | AMR | AMR | PHENICOL/QUINOLO | PHENICOL/QUINOL | BLASTX | 1050 | 1050 | 100 | 97,24 | 1050 | WP_004174783. | multidrug efflux RND transporter permease subunit OqxB5 |
| 15009_chromosome | *Phytobacter ursingii* | Pu-PT2 | | oqxA | contig_1 | 2402983 | 2404155 | - | multidrug efflux RND transporter | core | AMR | AMR | PHENICOL/QUINOLO | PHENICOL/QUINOL | BLASTX | 391 | 391 | 100 | 90,79 | 391 | WP_002914189. | multidrug efflux RND transporter periplasmic adaptor subunit Oqx |
| 15009_chromosome | *Phytobacter ursingii* | Pu-PT2 | | fieF | contig_1 | 5466212 | 5467084 | - | CDF family cation-efflux transpor | plus | STRESS | METAL | NA | NA | BLASTX | 291 | 300 | 97 | 87,97 | 291 | BAB89353.1 | CDF family cation-efflux transporter FieF |
| 15009_plasmid_AA831 | *Phytobacter ursingii* | Pu-PT2 | 2 | arsR | contig_2 | 5345 | 5695 | + | As(III)-sensing metalloregulatory | plus | STRESS | METAL | ARSENIC | ARSENIC | EXACTX | 117 | 117 | 100 | 100 | 117 | AAB09624.1 | As(III)-sensing metalloregulatory transcriptional repressor ArsR |
| 15009_plasmid_AA831 | *Phytobacter ursingii* | Pu-PT2 | 2 | arsD | contig_2 | 5746 | 6105 | + | arsenite efflux transporter metallo | plus | STRESS | METAL | ARSENIC | ARSENITE | BLASTX | 120 | 120 | 100 | 98,33 | 120 | AAB09625.1 | arsenite efflux transporter metallochaperone ArsD |
| 15009_plasmid_AA831 | *Phytobacter ursingii* | Pu-PT2 | 2 | arsA | contig_2 | 6126 | 7874 | + | arsenite efflux transporter ATPase | plus | STRESS | METAL | ARSENIC | ARSENITE | BLASTX | 583 | 583 | 100 | 98,97 | 583 | AAB09626.1 | arsenite efflux transporter ATPase subunit ArsA |
| 15009_plasmid_AA831 | *Phytobacter ursingii* | Pu-PT2 | 2 | arsB | contig_2 | 7926 | 9212 | + | arsenite efflux transporter membr | plus | STRESS | METAL | ARSENIC | ARSENITE | BLASTX | 429 | 429 | 100 | 98,37 | 429 | BAA24823.1 | arsenite efflux transporter membrane subunit ArsB |
| 15009_plasmid_AA831 | *Phytobacter ursingii* | Pu-PT2 | 2 | arsC | contig_2 | 9228 | 9650 | + | glutaredoxin-dependent arsenate | plus | STRESS | METAL | ARSENIC | ARSENATE | BLASTX | 141 | 141 | 100 | 99,29 | 141 | AAB09628.1 | glutaredoxin-dependent arsenate reductase |
| 15009_plasmid_AA831 | *Phytobacter ursingii* | Pu-PT2 | 2 | merE | contig_2 | 18966 | 19199 | - | broad-spectrum mercury transpor | plus | STRESS | METAL | MERCURY | MERCURY | EXACTX | 78 | 78 | 100 | 100 | 78 | AAC38236.1 | broad-spectrum mercury transporter MerE |
| 15009_plasmid_AA831 | *Phytobacter ursingii* | Pu-PT2 | 2 | merD | contig_2 | 19199 | 19561 | - | mercury resistance co-regulator M | plus | STRESS | METAL | MERCURY | MERCURY | BLASTX | 121 | 121 | 100 | 98,35 | 121 | AAC38221.1 | mercury resistance co-regulator MerD |
| 15009_plasmid_AA831 | *Phytobacter ursingii* | Pu-PT2 | 2 | merF | contig_2 | 21224 | 21466 | - | mercury resistance system transp | plus | STRESS | METAL | MERCURY | MERCURY | EXACTX | 81 | 81 | 100 | 100 | 81 | ABA25986.1 | mercury resistance system transport protein MerF |
| 15009_plasmid_AA831 | *Phytobacter ursingii* | Pu-PT2 | 2 | merP | contig_2 | 21475 | 21744 | - | mercury resistance system peripl | plus | STRESS | METAL | MERCURY | MERCURY | BLASTX | 90 | 91 | 98,9 | 93,33 | 90 | AAA98223.1 | mercury resistance system periplasmic binding protein MerP |
| 15009_plasmid_AA831 | *Phytobacter ursingii* | Pu-PT2 | 2 | merT | contig_2 | 21763 | 22110 | - | mercuric transport protein MerT | plus | STRESS | METAL | MERCURY | MERCURY | BLASTX | 116 | 116 | 100 | 93,97 | 116 | AAA98222.1 | mercuric transport protein MerT |
| 15009_plasmid_AA831 | *Phytobacter ursingii* | Pu-PT2 | 2 | merR | contig_2 | 22182 | 22613 | + | mercury resistance transcriptiona | plus | STRESS | METAL | MERCURY | MERCURY | BLASTX | 144 | 144 | 100 | 94,44 | 144 | AAC38229.1 | mercury resistance transcriptional regulator MerR |
| 15009_plasmid_AA831 | *Phytobacter ursingii* | Pu-PT2 | 2 | pcoS | contig_2 | 46660 | 48057 | - | copper resistance membrane spa | plus | STRESS | METAL | COPPER | COPPER | BLASTX | 466 | 466 | 100 | 98,71 | 466 | CAA58530.1 | copper resistance membrane spanning protein PcoS |
| 15009_plasmid_AA831 | *Phytobacter ursingii* | Pu-PT2 | 2 | pcoR | contig_2 | 48057 | 48734 | - | copper response regulator transc | plus | STRESS | METAL | COPPER | COPPER | EXACTX | 226 | 226 | 100 | 100 | 226 | CAA58529.1 | copper response regulator transcription factor PcoR |
| 15009_plasmid_AA831 | *Phytobacter ursingii* | Pu-PT2 | 2 | pcoD | contig_2 | 48792 | 49718 | - | copper resistance inner membran | plus | STRESS | METAL | COPPER | COPPER | EXACTX | 309 | 309 | 100 | 100 | 309 | CAA58528.1 | copper resistance inner membrane protein PcoD |
| 15009_plasmid_AA831 | *Phytobacter ursingii* | Pu-PT2 | 2 | pcoC | contig_2 | 49726 | 50103 | - | copper resistance system metallo | plus | STRESS | METAL | COPPER | COPPER | EXACTX | 126 | 126 | 100 | 100 | 126 | CAA58527.1 | copper resistance system metallochaperone PcoC |
| 15009_plasmid_AA831 | *Phytobacter ursingii* | Pu-PT2 | 2 | pcoB | contig_2 | 50146 | 51033 | - | copper-binding protein PcoB | plus | STRESS | METAL | COPPER | COPPER | BLASTX | 296 | 296 | 100 | 99,66 | 296 | CAA58526.1 | copper-binding protein PcoB |
| 15009_plasmid_AA831 | *Phytobacter ursingii* | Pu-PT2 | 2 | pcoA | contig_2 | 51042 | 52856 | - | multicopper oxidase PcoA | plus | STRESS | METAL | COPPER | COPPER | EXACTX | 605 | 605 | 100 | 100 | 605 | CAA58525.1 | multicopper oxidase PcoA |
| 15009_plasmid_AA831 | *Phytobacter ursingii* | Pu-PT2 | 2 | silP | contig_2 | 54841 | 57309 | - | Ag(+)-translocating P-type ATPas | plus | STRESS | METAL | SILVER | SILVER | BLASTX | 823 | 824 | 100 | 97,21 | 824 | AAD11750.1 | Ag(+)-translocating P-type ATPase SilP |
| 15009_plasmid_AA831 | *Phytobacter ursingii* | Pu-PT2 | 2 | silA | contig_2 | 57937 | 61080 | - | Cu(+)/Ag(+) efflux RND transport | plus | STRESS | METAL | COPPER/SILVER | COPPER/SILVER | BLASTX | 1048 | 1048 | 100 | 99,14 | 1048 | AAD11749.1 | Cu(+)/Ag(+) efflux RND transporter permease subunit SilA |
| 15009_plasmid_AA831 | *Phytobacter ursingii* | Pu-PT2 | 2 | silB | contig_2 | 61094 | 62383 | - | Cu(+)/Ag(+) efflux RND transport | plus | STRESS | METAL | COPPER/SILVER | COPPER/SILVER | BLASTX | 430 | 430 | 100 | 96,05 | 430 | AAD11748.1 | Cu(+)/Ag(+) efflux RND transporter periplasmic adaptor subunit Si |
| 15009_plasmid_AA831 | *Phytobacter ursingii* | Pu-PT2 | 2 | silF | contig_2 | 62500 | 62850 | - | Cu(+)/Ag(+) efflux RND transport | plus | STRESS | METAL | COPPER/SILVER | COPPER/SILVER | BLASTX | 117 | 117 | 100 | 96,58 | 117 | KGL71342.1 | Cu(+)/Ag(+) efflux RND transporter periplasmic metallochaperone |
| 15009_plasmid_AA831 | *Phytobacter ursingii* | Pu-PT2 | 2 | silC | contig_2 | 62883 | 64265 | - | Cu(+)/Ag(+) efflux RND transport | plus | STRESS | METAL | COPPER/SILVER | COPPER/SILVER | BLASTX | 461 | 461 | 100 | 96,75 | 461 | SPD-PT96884.1 | Cu(+)/Ag(+) efflux RND transporter outer membrane channel SilC |
| 15009_plasmid_AA831 | *Phytobacter ursingii* | Pu-PT2 | 2 | silR | contig_2 | 64455 | 65132 | + | copper/silver response regulator | plus | STRESS | METAL | COPPER/SILVER | COPPER/SILVER | BLASTX | 226 | 226 | 100 | 97,79 | 226 | SPD-PT96883.1 | copper/silver response regulator transcription factor SilR |
| 15009_plasmid_AA831 | *Phytobacter ursingii* | Pu-PT2 | 2 | silS | contig_2 | 65128 | 66597 | + | copper/silver sensor histidine kina | plus | STRESS | METAL | COPPER/SILVER | COPPER/SILVER | BLASTX | 490 | 491 | 99,8 | 98,98 | 490 | SPD-PT96882.1 | copper/silver sensor histidine kinase SilS |
| 15009_plasmid_AA831 | *Phytobacter ursingii* | Pu-PT2 | 2 | ncrY | contig_2 | 94875 | 95294 | - | nickel resistance OB fold protein | plus | STRESS | METAL | NICKEL | NICKEL | EXACTX | 140 | 140 | 100 | 100 | 140 | ABF61437.1 | nickel resistance OB fold protein NcrY |
| 15009_plasmid_AA831 | *Phytobacter ursingii* | Pu-PT2 | 2 | ncrC | contig_2 | 95459 | 96586 | - | Ni(II)/Co(II) efflux transporter perm | plus | STRESS | METAL | COPPER/NICKEL | COPPER/NICKEL | EXACTX | 376 | 376 | 100 | 100 | 376 | ADF64798.1 | Ni(II)/Co(II) efflux transporter permease subunit NcrC |
| 15009_plasmid_AA831 | *Phytobacter ursingii* | Pu-PT2 | 2 | ncrB | contig_2 | 96602 | 96868 | - | nickel-sensing transcriptional rep | plus | STRESS | METAL | NICKEL | NICKEL | EXACTX | 89 | 89 | 100 | 100 | 89 | ABF61435.1 | nickel-sensing transcriptional repressor NcrB |
| 15009_plasmid_AA831 | *Phytobacter ursingii* | Pu-PT2 | 2 | ncrA | contig_2 | 96977 | 98272 | - | Metal Resistance | plus | STRESS | METAL | NICKEL | NICKEL | EXACTX | 432 | 432 | 100 | 100 | 432 | ABF61434.1 | Metal Resistance |
| 15123_chromosome | *Phytobacter diazotrophicus* | PD-PT1 | | silS | S84974_KC:i:4777859 | 5103 | 6572 | - | copper/silver sensor histidine kina | plus | STRESS | METAL | COPPER/SILVER | COPPER/SILVER | BLASTX | 490 | 491 | 99,8 | 98,78 | 490 | SPD-PT96882.1 | copper/silver sensor histidine kinase SilS |
| 15123_chromosome | *Phytobacter diazotrophicus* | PD-PT1 | | silR | S84974_KC:i:4777859 | 6568 | 7245 | - | copper/silver response regulator | plus | STRESS | METAL | COPPER/SILVER | COPPER/SILVER | BLASTX | 226 | 226 | 100 | 97,79 | 226 | SPD-PT96883.1 | copper/silver response regulator transcription factor SilR |
| 15123_chromosome | *Phytobacter diazotrophicus* | PD-PT1 | | silC | S84974_KC:i:4777859 | 7435 | 8817 | + | Cu(+)/Ag(+) efflux RND transport | plus | STRESS | METAL | COPPER/SILVER | COPPER/SILVER | BLASTX | 461 | 461 | 100 | 96,96 | 461 | SPD-PT96884.1 | Cu(+)/Ag(+) efflux RND transporter outer membrane channel SilC |
| 15123_chromosome | *Phytobacter diazotrophicus* | PD-PT1 | | silF | S84974_KC:i:4777859 | 8850 | 9200 | + | Cu(+)/Ag(+) efflux RND transport | plus | STRESS | METAL | COPPER/SILVER | COPPER/SILVER | BLASTX | 117 | 117 | 100 | 96,58 | 117 | KGL71342.1 | Cu(+)/Ag(+) efflux RND transporter periplasmic metallochaperone |
| 15123_chromosome | *Phytobacter diazotrophicus* | PD-PT1 | | silB | S84974_KC:i:4777859 | 9317 | 10606 | + | Cu(+)/Ag(+) efflux RND transport | plus | STRESS | METAL | COPPER/SILVER | COPPER/SILVER | BLASTX | 430 | 430 | 100 | 96,28 | 430 | AAD11748.1 | Cu(+)/Ag(+) efflux RND transporter periplasmic adaptor subunit Si |
| 15123_chromosome | *Phytobacter diazotrophicus* | PD-PT1 | | silA | S84974_KC:i:4777859 | 10620 | 13763 | + | Cu(+)/Ag(+) efflux RND transport | plus | STRESS | METAL | COPPER/SILVER | COPPER/SILVER | BLASTX | 1048 | 1048 | 100 | 99,33 | 1048 | AAD11749.1 | Cu(+)/Ag(+) efflux RND transporter permease subunit SilA |
| 15123_chromosome | *Phytobacter diazotrophicus* | PD-PT1 | | silP | S84974_KC:i:4777859 | 14391 | 16859 | + | Ag(+)-translocating P-type ATPas | plus | STRESS | METAL | SILVER | SILVER | BLASTX | 823 | 824 | 100 | 98,3 | 824 | AAD11750.1 | Ag(+)-translocating P-type ATPase SilP |
| 15123_chromosome | *Phytobacter diazotrophicus* | PD-PT1 | | pcoA | S84974_KC:i:4777859 | 18844 | 20658 | + | multicopper oxidase PcoA | plus | STRESS | METAL | COPPER | COPPER | EXACTX | 605 | 605 | 100 | 100 | 605 | CAA58525.1 | multicopper oxidase PcoA |
| 15123_chromosome | *Phytobacter diazotrophicus* | PD-PT1 | | pcoB | S84974_KC:i:4777859 | 20667 | 21554 | + | copper-binding protein PcoB | plus | STRESS | METAL | COPPER | COPPER | EXACTX | 296 | 296 | 100 | 100 | 296 | CAA58526.1 | copper-binding protein PcoB |
| 15123_chromosome | *Phytobacter diazotrophicus* | PD-PT1 | | pcoC | S84974_KC:i:4777859 | 21597 | 21974 | + | copper resistance system metallo | plus | STRESS | METAL | COPPER | COPPER | EXACTX | 126 | 126 | 100 | 100 | 126 | CAA58527.1 | copper resistance system metallochaperone PcoC |
| 15123_chromosome | *Phytobacter diazotrophicus* | PD-PT1 | | pcoD | S84974_KC:i:4777859 | 21982 | 22908 | + | copper resistance inner membran | plus | STRESS | METAL | COPPER | COPPER | BLASTX | 309 | 309 | 100 | 99,68 | 309 | CAA58528.1 | copper resistance inner membrane protein PcoD |
| 15123_chromosome | *Phytobacter diazotrophicus* | PD-PT1 | | pcoR | S84974_KC:i:4777859 | 22966 | 23643 | + | copper response regulator transc | plus | STRESS | METAL | COPPER | COPPER | BLASTX | 226 | 226 | 100 | 99,56 | 226 | CAA58529.1 | copper response regulator transcription factor PcoR |
| 15123_chromosome | *Phytobacter diazotrophicus* | PD-PT1 | | pcoS | S84974_KC:i:4777859 | 23643 | 25040 | + | copper resistance membrane spa | plus | STRESS | METAL | COPPER | COPPER | BLASTX | 466 | 466 | 100 | 98,71 | 466 | CAA58530.1 | copper resistance membrane spanning protein PcoS |
| 15123_chromosome | *Phytobacter diazotrophicus* | PD-PT1 | | arsC | S87224_KC:i:16001499 | 36873 | 37295 | - | glutaredoxin-dependent arsenate | plus | STRESS | METAL | ARSENIC | ARSENATE | BLASTX | 141 | 141 | 100 | 92,2 | 141 | BAA24824.1 | glutaredoxin-dependent arsenate reductase |
| 15123_chromosome | *Phytobacter diazotrophicus* | PD-PT1 | | oqxB | S87881_KC:i:2732355 | 3691 | 6840 | - | multidrug efflux RND transporter | core | AMR | AMR | PHENICOL/QUINOLO | PHENICOL/QUINOL | BLASTX | 1050 | 1050 | 100 | 97,05 | 1050 | WP_004174783. | multidrug efflux RND transporter permease subunit OqxB5 |
| 15123_chromosome | *Phytobacter diazotrophicus* | PD-PT1 | | oqxA | S87881_KC:i:2732355 | 6867 | 8039 | - | multidrug efflux RND transporter | core | AMR | AMR | PHENICOL/QUINOLO | PHENICOL/QUINOL | BLASTX | 391 | 391 | 100 | 90,54 | 391 | WP_002914189. | multidrug efflux RND transporter periplasmic adaptor subunit Oqx |
| 15123_chromosome | *Phytobacter diazotrophicus* | PD-PT1 | | fieF | S87899_KC:i:32916062 | 63674 | 64549 | - | CDF family cation-efflux transpor | plus | STRESS | METAL | NA | NA | BLASTX | 292 | 300 | 97,33 | 88,36 | 292 | BAE77395.1 | CDF family cation-efflux transporter FieF |
| 15123_plasmid_0 | *Phytobacter diazotrophicus* | PD-PT1 | 1 | sul1 | S66892_KC:i:729551 | 28 | 864 | - | sulfonamide-resistant dihydropter | core | AMR | AMR | SULFONAMIDE | SULFONAMIDE | EXACTX | 279 | 279 | 100 | 100 | 279 | WP_000259031. | sulfonamide-resistant dihydropteroate synthase Sul1 |
| 15123_plasmid_0 | *Phytobacter diazotrophicus* | PD-PT1 | 1 | qacE | S66892_KC:i:729551 | 861 | 1133 | - | quaternary ammonium compound | core | STRESS | BIOCIDE | QUATERNARY AMM | QUATERNARY AMM | PARTIAL_CO | 91 | 115 | 79,13 | 100 | 91 | WP_000679427. | quaternary ammonium compound efflux SMR transporter QacE de |
| 15123_plasmid_0 | *Phytobacter diazotrophicus* | PD-PT1 | 1 | blaSHV-12 | S77121_KC:i:1550902 | 150 | 1007 | + | extended-spectrum class A beta-l | core | AMR | AMR | BETA-LACTAM | CEFIDEROCOL/CEF | ALLELEX | 286 | 286 | 100 | 100 | 286 | WP_002904004. | extended-spectrum class A beta-lactamase SHV-12 |
| 15123_plasmid_0 | *Phytobacter diazotrophicus* | PD-PT1 | 1 | blaDHA-7 | S82400_KC:i:4976234 | 1384 | 2520 | + | extended-spectrum class C beta- | core | AMR | AMR | BETA-LACTAM | CEPHALOSPORIN | ALLELEX | 379 | 379 | 100 | 100 | 379 | WP_058648119. | extended-spectrum class C beta-lactamase DHA-7 |
| 15123_plasmid_0 | *Phytobacter diazotrophicus* | PD-PT1 | 1 | qnrB4 | S82400_KC:i:4976234 | 6647 | 7288 | + | quinolone resistance pentapeptid | core | AMR | AMR | QUINOLONE | QUINOLONE | ALLELEX | 214 | 214 | 100 | 100 | 214 | WP_017900990. | quinolone resistance pentapeptide repeat protein QnrB4 |
| 15123_plasmid_0 | *Phytobacter diazotrophicus* | PD-PT1 | 1 | blaTEM-1 | S87176_KC:i:7515370 | 7947 | 8804 | + | broad-spectrum class A beta-lacta | core | AMR | AMR | BETA-LACTAM | BETA-LACTAM | ALLELEX | 286 | 286 | 100 | 100 | 286 | WP_000027057. | broad-spectrum class A beta-lactamase TEM-1 |
| 15123_plasmid_0 | *Phytobacter diazotrophicus* | PD-PT1 | 1 | merR | S87176_KC:i:7515370 | 15403 | 15828 | - | mercury resistance transcriptiona | plus | STRESS | METAL | MERCURY | MERCURY | BLASTX | 142 | 144 | 98,61 | 92,96 | 142 | CAA77320.1 | mercury resistance transcriptional regulator MerR |
| 15123_plasmid_0 | *Phytobacter diazotrophicus* | PD-PT1 | 1 | merT | S87176_KC:i:7515370 | 15918 | 16262 | + | mercuric transport protein MerT | plus | STRESS | METAL | MERCURY | MERCURY | BLASTX | 115 | 116 | 99,14 | 99,13 | 115 | CAA70196.1 | mercuric transport protein MerT |
| 15123_plasmid_0 | *Phytobacter diazotrophicus* | PD-PT1 | 1 | merA | S87176_KC:i:7515370 | 17048 | 18730 | + | mercury(II) reductase | plus | STRESS | METAL | MERCURY | MERCURY | BLASTX | 561 | 561 | 100 | 93,05 | 561 | ACU65296.1 | mercury(II) reductase |
| 15123_plasmid_0 | *Phytobacter diazotrophicus* | PD-PT1 | 1 | merD | S87176_KC:i:7515370 | 18751 | 19113 | + | mercury resistance co-regulator M | plus | STRESS | METAL | MERCURY | MERCURY | BLASTX | 121 | 121 | 100 | 90,08 | 121 | AAC38221.1 | mercury resistance co-regulator MerD |
| 15123_plasmid_0 | *Phytobacter diazotrophicus* | PD-PT1 | 1 | merE | S87176_KC:i:7515370 | 19113 | 19346 | + | broad-spectrum mercury transpor | plus | STRESS | METAL | MERCURY | MERCURY | BLASTX | 78 | 78 | 100 | 96,15 | 78 | AAC38236.1 | broad-spectrum mercury transporter MerE |
| 15123_plasmid_0 | *Phytobacter diazotrophicus* | PD-PT1 | 1 | aac(6')-IIc | S87901_KC:i:2750737 | 1992 | 2570 | + | aminoglycoside N-acetyltransfera | core | AMR | AMR | AMINOGLYCOSIDE | GENTAMICIN/KANA | EXACTX | 193 | 193 | 100 | 100 | 193 | WP_012695484. | aminoglycoside N-acetyltransferase AAC(6')-IIc |
| 15123_plasmid_0 | *Phytobacter diazotrophicus* | PD-PT1 | 1 | aac(3)-IIg | S87901_KC:i:2750737 | 4658 | 5464 | + | aminoglycoside N-acetyltransfera | core | AMR | AMR | AMINOGLYCOSIDE | GENTAMICIN | EXACTX | 269 | 269 | 100 | 100 | 269 | WP_012695485. | aminoglycoside N-acetyltransferase AAC(3)-IIg |
| 15123_plasmid_0 | *Phytobacter diazotrophicus* | PD-PT1 | 1 | arr | S87901_KC:i:2750737 | 5595 | 6005 | + | NAD(+)--rifampin ADP-ribosyltran | core | AMR | AMR | RIFAMYCIN | RIFAMYCIN | EXACTX | 137 | 137 | 100 | 100 | 137 | WP_012695486. | NAD(+)--rifampin ADP-ribosyltransferase |
| 15123_plasmid_0 | *Phytobacter diazotrophicus* | PD-PT1 | 1 | ere(A) | S87901_KC:i:2750737 | 6889 | 7926 | + | EreA family erythromycin esteras | core | AMR | AMR | MACROLIDE | ERYTHROMYCIN | PARTIALX | 346 | 408 | 84,8 | 100 | 346 | WP_021566672. | EreA family erythromycin esterase |
| 15682_chromosome | *Phytobacter ursingii* | Pu-PT2 | | arsA | S21835_KC:i:447058 | 768 | 2513 | - | arsenite efflux transporter ATPase | plus | STRESS | METAL | ARSENIC | ARSENITE | BLASTX | 582 | 583 | 99,83 | 93,99 | 582 | BAA24822.1 | arsenite efflux transporter ATPase subunit ArsA |
| 15682_chromosome | *Phytobacter ursingii* | Pu-PT2 | | arsD | S21835_KC:i:447058 | 2534 | 2893 | - | arsenite efflux transporter metallo | plus | STRESS | METAL | ARSENIC | ARSENITE | BLASTX | 120 | 120 | 100 | 91,67 | 120 | AAB09625.1 | arsenite efflux transporter metallochaperone ArsD |
| 15682_chromosome | *Phytobacter ursingii* | Pu-PT2 | | arsR | S21835_KC:i:447058 | 2944 | 3291 | - | As(III)-sensing metalloregulatory | plus | STRESS | METAL | ARSENIC | ARSENIC | BLASTX | 116 | 116 | 100 | 88,79 | 116 | AET17094.1 | As(III)-sensing metalloregulatory transcriptional repressor ArsR |
| 15682_chromosome | *Phytobacter ursingii* | Pu-PT2 | | fieF | S36734_KC:i:22298951 | 74282 | 75154 | + | CDF family cation-efflux transpor | plus | STRESS | METAL | NA | NA | BLASTX | 291 | 300 | 97 | 87,97 | 291 | BAB89353.1 | CDF family cation-efflux transporter FieF |
| 15682_chromosome | *Phytobacter ursingii* | Pu-PT2 | | oqxA | S38072_KC:i:7084624 | 19891 | 21063 | + | multidrug efflux RND transporter | core | AMR | AMR | PHENICOL/QUINOLO | PHENICOL/QUINOL | BLASTX | 391 | 391 | 100 | 90,79 | 391 | WP_002914189. | multidrug efflux RND transporter periplasmic adaptor subunit Oqx |
| 15682_chromosome | *Phytobacter ursingii* | Pu-PT2 | | oqxB | S38072_KC:i:7084624 | 21090 | 24239 | + | multidrug efflux RND transporter | core | AMR | AMR | PHENICOL/QUINOLO | PHENICOL/QUINOL | BLASTX | 1050 | 1050 | 100 | 97,24 | 1050 | WP_004174783. | multidrug efflux RND transporter permease subunit OqxB5 |
| 15682_chromosome | *Phytobacter ursingii* | Pu-PT2 | | arsC | S38072_KC:i:7084624 | 51586 | 52008 | - | glutaredoxin-dependent arsenate | plus | STRESS | METAL | ARSENIC | ARSENATE | BLASTX | 141 | 141 | 100 | 95,04 | 141 | BAA24824.1 | glutaredoxin-dependent arsenate reductase |
| 15682_plasmid_0 | *Phytobacter ursingii* | Pu-PT2 | 2 | merR | S37496_KC:i:4407751 | 5098 | 5529 | - | mercury resistance transcriptiona | plus | STRESS | METAL | MERCURY | MERCURY | BLASTX | 144 | 144 | 100 | 94,44 | 144 | AAC38229.1 | mercury resistance transcriptional regulator MerR |
| 15682_plasmid_0 | *Phytobacter ursingii* | Pu-PT2 | 2 | merT | S37496_KC:i:4407751 | 5601 | 5948 | + | mercuric transport protein MerT | plus | STRESS | METAL | MERCURY | MERCURY | BLASTX | 116 | 116 | 100 | 93,97 | 116 | AAA98222.1 | mercuric transport protein MerT |
| 15682_plasmid_0 | *Phytobacter ursingii* | Pu-PT2 | 2 | merP | S37496_KC:i:4407751 | 5967 | 6236 | + | mercury resistance system peripl | plus | STRESS | METAL | MERCURY | MERCURY | BLASTX | 90 | 91 | 98,9 | 93,33 | 90 | AAA98223.1 | mercury resistance system periplasmic binding protein MerP |
| 15682_plasmid_0 | *Phytobacter ursingii* | Pu-PT2 | 2 | merF | S37496_KC:i:4407751 | 6245 | 6487 | + | mercury resistance system transp | plus | STRESS | METAL | MERCURY | MERCURY | EXACTX | 81 | 81 | 100 | 100 | 81 | ABA25986.1 | mercury resistance system transport protein MerF |

| | | | | | | | | | | | | | | | | | | | | | | |
|---|---|---|---|---|---|---|---|---|---|---|---|---|---|---|---|---|---|---|---|---|---|---|
| 15682_plasmid_0 | *Phytobacter ursingii* | Pu-PT2 | 2 | merD | S37496_KC:i:4407751 | 8150 | 8512 | + | mercury resistance co-regulator M | plus | STRESS | METAL | MERCURY | MERCURY | BLASTX | 121 | 121 | 100 | 98,35 | 121 | AAC38221.1 | mercury resistance co-regulator MerD |
| 15682_plasmid_0 | *Phytobacter ursingii* | Pu-PT2 | 2 | merE | S37496_KC:i:4407751 | 8512 | 8745 | + | broad-spectrum mercury transpor | plus | STRESS | METAL | MERCURY | MERCURY | EXACTX | 78 | 78 | 100 | 100 | 78 | AAC38236.1 | broad-spectrum mercury transporter MerE |
| 15682_plasmid_0 | *Phytobacter ursingii* | Pu-PT2 | 2 | arsC | S37496_KC:i:4407751 | 18061 | 18483 | - | glutaredoxin-dependent arsenate | plus | STRESS | METAL | ARSENIC | ARSENATE | BLASTX | 141 | 141 | 100 | 99,29 | 141 | AAB09628.1 | glutaredoxin-dependent arsenate reductase |
| 15682_plasmid_0 | *Phytobacter ursingii* | Pu-PT2 | 2 | ncrA | S37502_KC:i:3655787 | 8605 | 9900 | + | Metal Resistance | plus | STRESS | METAL | NICKEL | NICKEL | EXACTX | 432 | 432 | 100 | 100 | 432 | ABF61434.1 | Metal Resistance |
| 15682_plasmid_0 | *Phytobacter ursingii* | Pu-PT2 | 2 | ncrB | S37502_KC:i:3655787 | 10009 | 10275 | + | nickel-sensing transcriptional rep | plus | STRESS | METAL | NICKEL | NICKEL | EXACTX | 89 | 89 | 100 | 100 | 89 | ABF61435.1 | nickel-sensing transcriptional repressor NcrB |
| 15682_plasmid_0 | *Phytobacter ursingii* | Pu-PT2 | 2 | ncrC | S37502_KC:i:3655787 | 10291 | 11418 | + | Ni(II)/Co(II) efflux transporter perm | plus | STRESS | METAL | COPPER/NICKEL | COPPER/NICKEL | EXACTX | 376 | 376 | 100 | 100 | 376 | ADF64798.1 | Ni(II)/Co(II) efflux transporter permease subunit NcrC |
| 15682_plasmid_0 | *Phytobacter ursingii* | Pu-PT2 | 2 | ncrY | S37502_KC:i:3655787 | 11583 | 12002 | + | nickel resistance OB fold protein | plus | STRESS | METAL | NICKEL | NICKEL | EXACTX | 140 | 140 | 100 | 100 | 140 | ABF61437.1 | nickel resistance OB fold protein NcrY |
| 15682_plasmid_0 | *Phytobacter ursingii* | Pu-PT2 | 2 | pcoS | S38165_KC:i:8195993 | 2514 | 3911 | - | copper resistance membrane spa | plus | STRESS | METAL | COPPER | COPPER | BLASTX | 466 | 466 | 100 | 98,71 | 466 | CAA58530.1 | copper resistance membrane spanning protein PcoS |
| 15682_plasmid_0 | *Phytobacter ursingii* | Pu-PT2 | 2 | pcoR | S38165_KC:i:8195993 | 3911 | 4588 | - | copper response regulator transc | plus | STRESS | METAL | COPPER | COPPER | EXACTX | 226 | 226 | 100 | 100 | 226 | CAA58529.1 | copper response regulator transcription factor PcoR |
| 15682_plasmid_0 | *Phytobacter ursingii* | Pu-PT2 | 2 | pcoD | S38165_KC:i:8195993 | 4646 | 5572 | - | copper resistance inner membran | plus | STRESS | METAL | COPPER | COPPER | EXACTX | 309 | 309 | 100 | 100 | 309 | CAA58528.1 | copper resistance inner membrane protein PcoD |
| 15682_plasmid_0 | *Phytobacter ursingii* | Pu-PT2 | 2 | pcoC | S38165_KC:i:8195993 | 5580 | 5957 | - | copper resistance system metalloc | plus | STRESS | METAL | COPPER | COPPER | EXACTX | 126 | 126 | 100 | 100 | 126 | CAA58527.1 | copper resistance system metallochaperone PcoC |
| 15682_plasmid_0 | *Phytobacter ursingii* | Pu-PT2 | 2 | pcoB | S38165_KC:i:8195993 | 6000 | 6887 | - | copper-binding protein PcoB | plus | STRESS | METAL | COPPER | COPPER | BLASTX | 296 | 296 | 100 | 99,66 | 296 | CAA58526.1 | copper-binding protein PcoB |
| 15682_plasmid_0 | *Phytobacter ursingii* | Pu-PT2 | 2 | pcoA | S38165_KC:i:8195993 | 6896 | 8710 | - | multicopper oxidase PcoA | plus | STRESS | METAL | COPPER | COPPER | EXACTX | 605 | 605 | 100 | 100 | 605 | CAA58525.1 | multicopper oxidase PcoA |
| 15682_plasmid_0 | *Phytobacter ursingii* | Pu-PT2 | 2 | silP | S38165_KC:i:8195993 | 10695 | 13163 | - | Ag(+)-translocating P-type ATPas | plus | STRESS | METAL | SILVER | SILVER | BLASTX | 823 | 824 | 100 | 97,21 | 824 | AAD11750.1 | Ag(+)-translocating P-type ATPase SilP |
| 15682_plasmid_0 | *Phytobacter ursingii* | Pu-PT2 | 2 | silA | S38165_KC:i:8195993 | 13791 | 16934 | - | Cu(+)/Ag(+) efflux RND transport | plus | STRESS | METAL | COPPER/SILVER | COPPER/SILVER | BLASTX | 1048 | 1048 | 100 | 99,14 | 1048 | AAD11749.1 | Cu(+)/Ag(+) efflux RND transporter permease subunit SilA |
| 15682_plasmid_0 | *Phytobacter ursingii* | Pu-PT2 | 2 | silB | S38165_KC:i:8195993 | 16948 | 18237 | - | Cu(+)/Ag(+) efflux RND transport | plus | STRESS | METAL | COPPER/SILVER | COPPER/SILVER | BLASTX | 430 | 430 | 100 | 96,05 | 430 | AAD11748.1 | Cu(+)/Ag(+) efflux RND transporter periplasmic adaptor subunit Si |
| 15682_plasmid_0 | *Phytobacter ursingii* | Pu-PT2 | 2 | silF | S38165_KC:i:8195993 | 18354 | 18704 | - | Cu(+)/Ag(+) efflux RND transport | plus | STRESS | METAL | COPPER/SILVER | COPPER/SILVER | BLASTX | 117 | 117 | 100 | 96,58 | 117 | KGL71342.1 | Cu(+)/Ag(+) efflux RND transporter periplasmic metallochaperone |
| 15682_plasmid_0 | *Phytobacter ursingii* | Pu-PT2 | 2 | silC | S38165_KC:i:8195993 | 18737 | 20119 | - | Cu(+)/Ag(+) efflux RND transport | plus | STRESS | METAL | COPPER/SILVER | COPPER/SILVER | BLASTX | 461 | 461 | 100 | 96,75 | 461 | SPD-PT96884.1 | Cu(+)/Ag(+) efflux RND transporter outer membrane channel SilC |
| 15682_plasmid_0 | *Phytobacter ursingii* | Pu-PT2 | 2 | silR | S38165_KC:i:8195993 | 20309 | 20986 | + | copper/silver response regulator | plus | STRESS | METAL | COPPER/SILVER | COPPER/SILVER | BLASTX | 226 | 226 | 100 | 97,79 | 226 | SPD-PT96883.1 | copper/silver response regulator transcription factor SilR |
| 15682_plasmid_0 | *Phytobacter ursingii* | Pu-PT2 | 2 | silS | S38165_KC:i:8195993 | 20982 | 22451 | + | copper/silver sensor histidine kina | plus | STRESS | METAL | COPPER/SILVER | COPPER/SILVER | BLASTX | 490 | 491 | 99,8 | 98,98 | 490 | SPD-PT96882.1 | copper/silver sensor histidine kinase SilS |
| 15682_plasmid_0 | *Phytobacter ursingii* | Pu-PT2 | 2 | arsR | S38313_KC:i:4421545 | 17334 | 17684 | + | As(III)-sensing metalloregulatory | plus | STRESS | METAL | ARSENIC | ARSENIC | EXACTX | 117 | 117 | 100 | 100 | 117 | AAB09624.1 | As(III)-sensing metalloregulatory transcriptional repressor ArsR |
| 15682_plasmid_0 | *Phytobacter ursingii* | Pu-PT2 | 2 | arsD | S38313_KC:i:4421545 | 17735 | 18094 | + | arsenite efflux transporter metalloc | plus | STRESS | METAL | ARSENIC | ARSENITE | BLASTX | 120 | 120 | 100 | 98,33 | 120 | AAB09625.1 | arsenite efflux transporter metallochaperone ArsD |
| 15682_plasmid_0 | *Phytobacter ursingii* | Pu-PT2 | 2 | arsA | S38313_KC:i:4421545 | 18115 | 19863 | + | arsenite efflux transporter ATPase | plus | STRESS | METAL | ARSENIC | ARSENITE | BLASTX | 583 | 583 | 100 | 98,97 | 583 | AAB09626.1 | arsenite efflux transporter ATPase subunit ArsA |
| 15682_plasmid_0 | *Phytobacter ursingii* | Pu-PT2 | 2 | arsB | S38313_KC:i:4421545 | 19915 | 20628 | + | arsenite efflux transporter membr | plus | STRESS | METAL | ARSENIC | ARSENITE | PARTIAL_CO | 238 | 429 | 55,48 | 98,32 | 238 | BAA24823.1 | arsenite efflux transporter membrane subunit ArsB |
| 15787_chromosome | *Phytobacter diazotrophicus* | PD-PT3 | | arsC | contig_1 | 2497125 | 2497547 | + | glutaredoxin-dependent arsenate | plus | STRESS | METAL | ARSENIC | ARSENATE | BLASTX | 141 | 141 | 100 | 92,2 | 141 | BAA24824.1 | glutaredoxin-dependent arsenate reductase |
| 15787_chromosome | *Phytobacter diazotrophicus* | PD-PT3 | | oqxA | contig_1 | 3216043 | 3217215 | + | multidrug efflux RND transporter | core | AMR | AMR | PHENICOL/QUINOLO | PHENICOL/QUINOL | BLASTX | 391 | 391 | 100 | 90,79 | 391 | WP_002914189. | multidrug efflux RND transporter periplasmic adaptor subunit OqxA |
| 15787_chromosome | *Phytobacter diazotrophicus* | PD-PT3 | | oqxB | contig_1 | 3217242 | 3220391 | + | multidrug efflux RND transporter | core | AMR | AMR | PHENICOL/QUINOLO | PHENICOL/QUINOL | BLASTX | 1050 | 1050 | 100 | 97,05 | 1050 | WP_004174783. | multidrug efflux RND transporter permease subunit OqxB5 |
| 15787_chromosome | *Phytobacter diazotrophicus* | PD-PT3 | | fieF | contig_1 | 5602055 | 5602930 | - | CDF family cation-efflux transpor | plus | STRESS | METAL | NA | NA | BLASTX | 292 | 300 | 97,33 | 88,36 | 292 | BAE77395.1 | CDF family cation-efflux transporter FieF |
| 15787_plasmid_AA831 | *Phytobacter diazotrophicus* | PD-PT3 | 2 | merE | contig_2 | 16358 | 16591 | - | broad-spectrum mercury transpor | plus | STRESS | METAL | MERCURY | MERCURY | EXACTX | 78 | 78 | 100 | 100 | 78 | AAC38236.1 | broad-spectrum mercury transporter MerE |
| 15787_plasmid_AA831 | *Phytobacter diazotrophicus* | PD-PT3 | 2 | merD | contig_2 | 16591 | 16953 | - | mercury resistance co-regulator M | plus | STRESS | METAL | MERCURY | MERCURY | BLASTX | 121 | 121 | 100 | 98,35 | 121 | AAC38221.1 | mercury resistance co-regulator MerD |
| 15787_plasmid_AA831 | *Phytobacter diazotrophicus* | PD-PT3 | 2 | merF | contig_2 | 18616 | 18858 | - | mercury resistance system transp | plus | STRESS | METAL | MERCURY | MERCURY | EXACTX | 81 | 81 | 100 | 100 | 81 | ABA25986.1 | mercury resistance system transport protein MerF |
| 15787_plasmid_AA831 | *Phytobacter diazotrophicus* | PD-PT3 | 2 | merP | contig_2 | 18867 | 19136 | - | mercury resistance system peripl | plus | STRESS | METAL | MERCURY | MERCURY | BLASTX | 90 | 91 | 98,9 | 93,33 | 90 | AAA98223.1 | mercury resistance system periplasmic binding protein MerP |
| 15787_plasmid_AA831 | *Phytobacter diazotrophicus* | PD-PT3 | 2 | merT | contig_2 | 19155 | 19502 | - | mercuric transport protein MerT | plus | STRESS | METAL | MERCURY | MERCURY | BLASTX | 116 | 116 | 100 | 93,97 | 116 | AAA98222.1 | mercuric transport protein MerT |
| 15787_plasmid_AA831 | *Phytobacter diazotrophicus* | PD-PT3 | 2 | merR | contig_2 | 19574 | 20005 | + | mercury resistance transcriptiona | plus | STRESS | METAL | MERCURY | MERCURY | BLASTX | 144 | 144 | 100 | 94,44 | 144 | AAC38229.1 | mercury resistance transcriptional regulator MerR |
| 15787_plasmid_AA831 | *Phytobacter diazotrophicus* | PD-PT3 | 2 | pcoS | contig_2 | 51147 | 52544 | - | copper resistance membrane spa | plus | STRESS | METAL | COPPER | COPPER | BLASTX | 466 | 466 | 100 | 98,71 | 466 | CAA58530.1 | copper resistance membrane spanning protein PcoS |
| 15787_plasmid_AA831 | *Phytobacter diazotrophicus* | PD-PT3 | 2 | pcoR | contig_2 | 52544 | 53221 | - | copper response regulator transc | plus | STRESS | METAL | COPPER | COPPER | EXACTX | 226 | 226 | 100 | 100 | 226 | CAA58529.1 | copper response regulator transcription factor PcoR |
| 15787_plasmid_AA831 | *Phytobacter diazotrophicus* | PD-PT3 | 2 | pcoD | contig_2 | 53279 | 54205 | - | copper resistance inner membran | plus | STRESS | METAL | COPPER | COPPER | EXACTX | 309 | 309 | 100 | 100 | 309 | CAA58528.1 | copper resistance inner membrane protein PcoD |
| 15787_plasmid_AA831 | *Phytobacter diazotrophicus* | PD-PT3 | 2 | pcoC | contig_2 | 54213 | 54590 | - | copper resistance system metalloc | plus | STRESS | METAL | COPPER | COPPER | EXACTX | 126 | 126 | 100 | 100 | 126 | CAA58527.1 | copper resistance system metallochaperone PcoC |
| 15787_plasmid_AA831 | *Phytobacter diazotrophicus* | PD-PT3 | 2 | pcoB | contig_2 | 54633 | 55520 | - | copper-binding protein PcoB | plus | STRESS | METAL | COPPER | COPPER | BLASTX | 296 | 296 | 100 | 99,66 | 296 | CAA58526.1 | copper-binding protein PcoB |
| 15787_plasmid_AA831 | *Phytobacter diazotrophicus* | PD-PT3 | 2 | pcoA | contig_2 | 55529 | 57343 | - | multicopper oxidase PcoA | plus | STRESS | METAL | COPPER | COPPER | EXACTX | 605 | 605 | 100 | 100 | 605 | CAA58525.1 | multicopper oxidase PcoA |
| 15787_plasmid_AA831 | *Phytobacter diazotrophicus* | PD-PT3 | 2 | silP | contig_2 | 59328 | 61796 | - | Ag(+)-translocating P-type ATPas | plus | STRESS | METAL | SILVER | SILVER | BLASTX | 823 | 824 | 100 | 97,21 | 824 | AAD11750.1 | Ag(+)-translocating P-type ATPase SilP |
| 15787_plasmid_AA831 | *Phytobacter diazotrophicus* | PD-PT3 | 2 | silA | contig_2 | 62424 | 65567 | - | Cu(+)/Ag(+) efflux RND transport | plus | STRESS | METAL | COPPER/SILVER | COPPER/SILVER | BLASTX | 1048 | 1048 | 100 | 99,14 | 1048 | AAD11749.1 | Cu(+)/Ag(+) efflux RND transporter permease subunit SilA |
| 15787_plasmid_AA831 | *Phytobacter diazotrophicus* | PD-PT3 | 2 | silB | contig_2 | 65581 | 66870 | - | Cu(+)/Ag(+) efflux RND transport | plus | STRESS | METAL | COPPER/SILVER | COPPER/SILVER | BLASTX | 430 | 430 | 100 | 96,05 | 430 | AAD11748.1 | Cu(+)/Ag(+) efflux RND transporter periplasmic adaptor subunit Si |
| 15787_plasmid_AA831 | *Phytobacter diazotrophicus* | PD-PT3 | 2 | silF | contig_2 | 66987 | 67337 | - | Cu(+)/Ag(+) efflux RND transport | plus | STRESS | METAL | COPPER/SILVER | COPPER/SILVER | BLASTX | 117 | 117 | 100 | 96,58 | 117 | KGL71342.1 | Cu(+)/Ag(+) efflux RND transporter periplasmic metallochaperone |
| 15787_plasmid_AA831 | *Phytobacter diazotrophicus* | PD-PT3 | 2 | silC | contig_2 | 67370 | 68752 | - | Cu(+)/Ag(+) efflux RND transport | plus | STRESS | METAL | COPPER/SILVER | COPPER/SILVER | BLASTX | 461 | 461 | 100 | 96,75 | 461 | SPD-PT96884.1 | Cu(+)/Ag(+) efflux RND transporter outer membrane channel SilC |
| 15787_plasmid_AA831 | *Phytobacter diazotrophicus* | PD-PT3 | 2 | silR | contig_2 | 68942 | 69619 | + | copper/silver response regulator | plus | STRESS | METAL | COPPER/SILVER | COPPER/SILVER | BLASTX | 226 | 226 | 100 | 97,79 | 226 | SPD-PT96883.1 | copper/silver response regulator transcription factor SilR |
| 15787_plasmid_AA831 | *Phytobacter diazotrophicus* | PD-PT3 | 2 | silS | contig_2 | 69615 | 71084 | + | copper/silver sensor histidine kina | plus | STRESS | METAL | COPPER/SILVER | COPPER/SILVER | BLASTX | 490 | 491 | 99,8 | 98,98 | 490 | SPD-PT96882.1 | copper/silver sensor histidine kinase SilS |
| 15787_plasmid_AA831 | *Phytobacter diazotrophicus* | PD-PT3 | 2 | ncrY | contig_2 | 100594 | 101013 | - | nickel resistance OB fold protein | plus | STRESS | METAL | NICKEL | NICKEL | EXACTX | 140 | 140 | 100 | 100 | 140 | ABF61437.1 | nickel resistance OB fold protein NcrY |
| 15787_plasmid_AA831 | *Phytobacter diazotrophicus* | PD-PT3 | 2 | ncrC | contig_2 | 101178 | 102305 | - | Ni(II)/Co(II) efflux transporter perm | plus | STRESS | METAL | COPPER/NICKEL | COPPER/NICKEL | EXACTX | 376 | 376 | 100 | 100 | 376 | ADF64798.1 | Ni(II)/Co(II) efflux transporter permease subunit NcrC |
| 15787_plasmid_AA831 | *Phytobacter diazotrophicus* | PD-PT3 | 2 | ncrB | contig_2 | 102321 | 102587 | - | nickel-sensing transcriptional rep | plus | STRESS | METAL | NICKEL | NICKEL | EXACTX | 89 | 89 | 100 | 100 | 89 | ABF61435.1 | nickel-sensing transcriptional repressor NcrB |
| 15787_plasmid_AA831 | *Phytobacter diazotrophicus* | PD-PT3 | 2 | ncrA | contig_2 | 102696 | 103991 | - | Metal Resistance | plus | STRESS | METAL | NICKEL | NICKEL | EXACTX | 432 | 432 | 100 | 100 | 432 | ABF61434.1 | Metal Resistance |
| 16004_chromosome | *Phytobacter ursingii* | Pu-PT3 | | silS | contig_1 | 940426 | 941895 | - | copper/silver sensor histidine kina | plus | STRESS | METAL | COPPER/SILVER | COPPER/SILVER | BLASTX | 490 | 491 | 99,8 | 98,98 | 490 | SPD-PT96882.1 | copper/silver sensor histidine kinase SilS |
| 16004_chromosome | *Phytobacter ursingii* | Pu-PT3 | | silR | contig_1 | 941891 | 942568 | - | copper/silver response regulator | plus | STRESS | METAL | COPPER/SILVER | COPPER/SILVER | BLASTX | 226 | 226 | 100 | 97,79 | 226 | SPD-PT96883.1 | copper/silver response regulator transcription factor SilR |
| 16004_chromosome | *Phytobacter ursingii* | Pu-PT3 | | silC | contig_1 | 942758 | 944140 | + | Cu(+)/Ag(+) efflux RND transport | plus | STRESS | METAL | COPPER/SILVER | COPPER/SILVER | BLASTX | 461 | 461 | 100 | 96,96 | 461 | SPD-PT96884.1 | Cu(+)/Ag(+) efflux RND transporter outer membrane channel SilC |
| 16004_chromosome | *Phytobacter ursingii* | Pu-PT3 | | silF | contig_1 | 944173 | 944523 | + | Cu(+)/Ag(+) efflux RND transport | plus | STRESS | METAL | COPPER/SILVER | COPPER/SILVER | BLASTX | 117 | 117 | 100 | 96,58 | 117 | KGL71342.1 | Cu(+)/Ag(+) efflux RND transporter periplasmic metallochaperone |
| 16004_chromosome | *Phytobacter ursingii* | Pu-PT3 | | silB | contig_1 | 944640 | 945929 | + | Cu(+)/Ag(+) efflux RND transport | plus | STRESS | METAL | COPPER/SILVER | COPPER/SILVER | BLASTX | 430 | 430 | 100 | 96,28 | 430 | AAD11748.1 | Cu(+)/Ag(+) efflux RND transporter periplasmic adaptor subunit Si |
| 16004_chromosome | *Phytobacter ursingii* | Pu-PT3 | | silA | contig_1 | 945943 | 949086 | + | Cu(+)/Ag(+) efflux RND transport | plus | STRESS | METAL | COPPER/SILVER | COPPER/SILVER | BLASTX | 1048 | 1048 | 100 | 99,24 | 1048 | AAD11749.1 | Cu(+)/Ag(+) efflux RND transporter permease subunit SilA |
| 16004_chromosome | *Phytobacter ursingii* | Pu-PT3 | | silP | contig_1 | 949714 | 952182 | + | Ag(+)-translocating P-type ATPas | plus | STRESS | METAL | SILVER | SILVER | BLASTX | 823 | 824 | 100 | 98,42 | 824 | AAD11750.1 | Ag(+)-translocating P-type ATPase SilP |
| 16004_chromosome | *Phytobacter ursingii* | Pu-PT3 | | pcoA | contig_1 | 954167 | 955981 | + | multicopper oxidase PcoA | plus | STRESS | METAL | COPPER | COPPER | EXACTX | 605 | 605 | 100 | 100 | 605 | CAA58525.1 | multicopper oxidase PcoA |
| 16004_chromosome | *Phytobacter ursingii* | Pu-PT3 | | pcoB | contig_1 | 955990 | 956877 | + | copper-binding protein PcoB | plus | STRESS | METAL | COPPER | COPPER | EXACTX | 296 | 296 | 100 | 100 | 296 | CAA58526.1 | copper-binding protein PcoB |
| 16004_chromosome | *Phytobacter ursingii* | Pu-PT3 | | pcoC | contig_1 | 956920 | 957297 | + | copper resistance system metalloc | plus | STRESS | METAL | COPPER | COPPER | EXACTX | 126 | 126 | 100 | 100 | 126 | CAA58527.1 | copper resistance system metallochaperone PcoC |
| 16004_chromosome | *Phytobacter ursingii* | Pu-PT3 | | pcoD | contig_1 | 958656 | 959582 | + | copper resistance inner membran | plus | STRESS | METAL | COPPER | COPPER | BLASTX | 309 | 309 | 100 | 99,68 | 309 | CAA58528.1 | copper resistance inner membrane protein PcoD |
| 16004_chromosome | *Phytobacter ursingii* | Pu-PT3 | | pcoR | contig_1 | 959640 | 960317 | + | copper response regulator transc | plus | STRESS | METAL | COPPER | COPPER | BLASTX | 226 | 226 | 100 | 99,56 | 226 | CAA58529.1 | copper response regulator transcription factor PcoR |
| 16004_chromosome | *Phytobacter ursingii* | Pu-PT3 | | pcoS | contig_1 | 960317 | 961714 | + | copper resistance membrane spa | plus | STRESS | METAL | COPPER | COPPER | BLASTX | 466 | 466 | 100 | 98,71 | 466 | CAA58530.1 | copper resistance membrane spanning protein PcoS |
| 16004_chromosome | *Phytobacter ursingii* | Pu-PT3 | | oqxA | contig_1 | 3233215 | 3234387 | + | multidrug efflux RND transporter | core | AMR | AMR | PHENICOL/QUINOLO | PHENICOL/QUINOL | BLASTX | 391 | 391 | 100 | 91,3 | 391 | WP_002914189. | multidrug efflux RND transporter periplasmic adaptor subunit OqxA |
| 16004_chromosome | *Phytobacter ursingii* | Pu-PT3 | | oqxB | contig_1 | 3234414 | 3237563 | + | multidrug efflux RND transporter | core | AMR | AMR | PHENICOL/QUINOLO | PHENICOL/QUINOL | BLASTX | 1050 | 1050 | 100 | 97,24 | 1050 | WP_004174783. | multidrug efflux RND transporter permease subunit OqxB5 |
| 16004_chromosome | *Phytobacter ursingii* | Pu-PT3 | | arsC | contig_1 | 3276058 | 3276480 | - | glutaredoxin-dependent arsenate | plus | STRESS | METAL | ARSENIC | ARSENATE | BLASTX | 141 | 141 | 100 | 93,62 | 141 | BAA24824.1 | glutaredoxin-dependent arsenate reductase |
| 16004_chromosome | *Phytobacter ursingii* | Pu-PT3 | | arsB | contig_1 | 3276496 | 3277782 | - | arsenite efflux transporter membr | plus | STRESS | METAL | ARSENIC | ARSENITE | BLASTX | 429 | 429 | 100 | 96,04 | 429 | BAA24823.1 | arsenite efflux transporter membrane subunit ArsB |
| 16004_chromosome | *Phytobacter ursingii* | Pu-PT3 | | arsA | contig_1 | 3277836 | 3279581 | - | arsenite efflux transporter ATPase | plus | STRESS | METAL | ARSENIC | ARSENITE | BLASTX | 582 | 583 | 99,83 | 93,99 | 582 | BAA24822.1 | arsenite efflux transporter ATPase subunit ArsA |
| 16004_chromosome | *Phytobacter ursingii* | Pu-PT3 | | arsD | contig_1 | 3279602 | 3279961 | - | arsenite efflux transporter metalloc | plus | STRESS | METAL | ARSENIC | ARSENITE | BLASTX | 120 | 120 | 100 | 92,5 | 120 | AAB09625.1 | arsenite efflux transporter metallochaperone ArsD |
| 16004_chromosome | *Phytobacter ursingii* | Pu-PT3 | | arsR | contig_1 | 3280012 | 3280359 | - | As(III)-sensing metalloregulatory | plus | STRESS | METAL | ARSENIC | ARSENIC | BLASTX | 116 | 116 | 100 | 88,79 | 116 | AET17094.1 | As(III)-sensing metalloregulatory transcriptional repressor ArsR |
| 16004_chromosome | *Phytobacter ursingii* | Pu-PT3 | | fieF | contig_1 | 5395747 | 5396619 | - | CDF family cation-efflux transpor | plus | STRESS | METAL | NA | NA | BLASTX | 291 | 300 | 97 | 87,97 | 291 | BAB89353.1 | CDF family cation-efflux transporter FieF |
| 16004_plasmid_AA831 | *Phytobacter ursingii* | Pu-PT3 | 31 | merR | contig_2 | 42762 | 43193 | - | mercury resistance transcriptiona | plus | STRESS | METAL | MERCURY | MERCURY | BLASTX | 144 | 144 | 100 | 94,44 | 144 | AAC38229.1 | mercury resistance transcriptional regulator MerR |
| 16004_plasmid_AA831 | *Phytobacter ursingii* | Pu-PT3 | 31 | merT | contig_2 | 43265 | 43612 | + | mercuric transport protein MerT | plus | STRESS | METAL | MERCURY | MERCURY | BLASTX | 116 | 116 | 100 | 93,97 | 116 | AAA98222.1 | mercuric transport protein MerT |
| 16004_plasmid_AA831 | *Phytobacter ursingii* | Pu-PT3 | 31 | merP | contig_2 | 43631 | 43900 | + | mercury resistance system peripl | plus | STRESS | METAL | MERCURY | MERCURY | BLASTX | 90 | 91 | 98,9 | 93,33 | 90 | AAA98223.1 | mercury resistance system periplasmic binding protein MerP |
| 16004_plasmid_AA831 | *Phytobacter ursingii* | Pu-PT3 | 31 | merF | contig_2 | 43909 | 44151 | + | mercury resistance system transp | plus | STRESS | METAL | MERCURY | MERCURY | EXACTX | 81 | 81 | 100 | 100 | 81 | ABA25986.1 | mercury resistance system transport protein MerF |
| 16004_plasmid_AA831 | *Phytobacter ursingii* | Pu-PT3 | 31 | merD | contig_2 | 45814 | 46176 | + | mercury resistance co-regulator M | plus | STRESS | METAL | MERCURY | MERCURY | BLASTX | 121 | 121 | 100 | 98,35 | 121 | AAC38221.1 | mercury resistance co-regulator MerD |
| 16004_plasmid_AA831 | *Phytobacter ursingii* | Pu-PT3 | 31 | merE | contig_2 | 46176 | 46409 | + | broad-spectrum mercury transpor | plus | STRESS | METAL | MERCURY | MERCURY | EXACTX | 78 | 78 | 100 | 100 | 78 | AAC38236.1 | broad-spectrum mercury transporter MerE |
| 16158_chromosome | *Phytobacter ursingii* | Pu-PT4b | | hsp20 | S14330_KC:i:805176 | 1662 | 2228 | + | small heat shock protein sHSP20 | plus | STRESS | HEAT | NA | NA | EXACTX | 189 | 189 | 100 | 100 | 189 | CDY80020.1 | small heat shock protein sHSP20 |
| 16158_chromosome | *Phytobacter ursingii* | Pu-PT4b | | clpK | S14330_KC:i:805176 | 2337 | 5123 | + | heat shock survival AAA family AT | plus | STRESS | HEAT | NA | NA | BLASTX | 929 | 949 | 97,89 | 99,25 | 929 | ASF80763.1 | heat shock survival AAA family ATPase ClpK |
| 16158_chromosome | *Phytobacter ursingii* | Pu-PT4b | | fieF | S22927_KC:i:12919788 | 69211 | 70083 | + | CDF family cation-efflux transpor | plus | STRESS | METAL | NA | NA | BLASTX | 291 | 300 | 97 | 87,97 | 291 | BAB89353.1 | CDF family cation-efflux transporter FieF |
| 16158_plasmid_0 | *Phytobacter ursingii* | Pu-PT4b | 4 | merR | S23103_KC:i:1347267 | 64 | 489 | - | mercury resistance transcriptiona | plus | STRESS | METAL | MERCURY | MERCURY | BLASTX | 142 | 144 | 98,61 | 92,96 | 142 | CAA77320.1 | mercury resistance transcriptional regulator MerR |
| 16158_plasmid_0 | *Phytobacter ursingii* | Pu-PT4b | 4 | merT | S23103_KC:i:1347267 | 579 | 923 | + | mercuric transport protein MerT | plus | STRESS | METAL | MERCURY | MERCURY | BLASTX | 115 | 116 | 99,14 | 99,13 | 115 | CAA70196.1 | mercuric transport protein MerT |
| 16158_plasmid_0 | *Phytobacter ursingii* | Pu-PT4b | 4 | merA | S23103_KC:i:1347267 | 1709 | 3391 | + | mercury(II) reductase | plus | STRESS | METAL | MERCURY | MERCURY | BLASTX | 561 | 561 | 100 | 93,23 | 561 | ACU65296.1 | mercury(II) reductase |
| 16158_plasmid_0 | *Phytobacter ursingii* | Pu-PT4b | 4 | merD | S23103_KC:i:1347267 | 3412 | 3774 | + | mercury resistance co-regulator M | plus | STRESS | METAL | MERCURY | MERCURY | BLASTX | 121 | 121 | 100 | 90,08 | 121 | AAC38221.1 | mercury resistance co-regulator MerD |
| 16158_plasmid_0 | *Phytobacter ursingii* | Pu-PT4b | 4 | merE | S23103_KC:i:1347267 | 3774 | 4007 | + | broad-spectrum mercury transpor | plus | STRESS | METAL | MERCURY | MERCURY | BLASTX | 78 | 78 | 100 | 96,15 | 78 | AAC38236.1 | broad-spectrum mercury transporter MerE |
| 16158_plasmid_0 | *Phytobacter ursingii* | Pu-PT4b | 4 | pcoS | S33639_KC:i:4566016 | 921 | 2318 | - | copper resistance membrane spa | plus | STRESS | METAL | COPPER | COPPER | BLASTX | 466 | 466 | 100 | 98,71 | 466 | CAA58530.1 | copper resistance membrane spanning protein PcoS |
| 16158_plasmid_0 | *Phytobacter ursingii* | Pu-PT4b | 4 | pcoR | S33639_KC:i:4566016 | 2318 | 2995 | - | copper response regulator transc | plus | STRESS | METAL | COPPER | COPPER | EXACTX | 226 | 226 | 100 | 100 | 226 | CAA58529.1 | copper response regulator transcription factor PcoR |
| 16158_plasmid_0 | *Phytobacter ursingii* | Pu-PT4b | 4 | pcoD | S33639_KC:i:4566016 | 3053 | 3979 | - | copper resistance inner membran | plus | STRESS | METAL | COPPER | COPPER | EXACTX | 309 | 309 | 100 | 100 | 309 | CAA58528.1 | copper resistance inner membrane protein PcoD |
| 16158_plasmid_0 | *Phytobacter ursingii* | Pu-PT4b | 4 | pcoC | S33639_KC:i:4566016 | 3987 | 4364 | - | copper resistance system metalloc | plus | STRESS | METAL | COPPER | COPPER | EXACTX | 126 | 126 | 100 | 100 | 126 | CAA58527.1 | copper resistance system metallochaperone PcoC |
| 16158_plasmid_0 | *Phytobacter ursingii* | Pu-PT4b | 4 | pcoB | S33639_KC:i:4566016 | 4407 | 5294 | - | copper-binding protein PcoB | plus | STRESS | METAL | COPPER | COPPER | BLASTX | 296 | 296 | 100 | 99,66 | 296 | CAA58526.1 | copper-binding protein PcoB |

| | | | | | | | | | | | | | | | | | | | | | | |
|---|---|---|---|---|---|---|---|---|---|---|---|---|---|---|---|---|---|---|---|---|---|---|
| 16158_plasmid_0 | *Phytobacter ursingii* | Pu-PT4b | 4 | pcoA | S33639_KC:i:4566016 | 5303 | 7117 | - | multicopper oxidase PcoA | plus | STRESS | METAL | COPPER | COPPER | EXACTX | 605 | 605 | 100 | 100 | 605 | CAA58525.1 | multicopper oxidase PcoA |
| 16158_plasmid_0 | *Phytobacter ursingii* | Pu-PT4b | 4 | silP | S33639_KC:i:4566016 | 9102 | 11570 | - | Ag(+)-translocating P-type ATPas | plus | STRESS | METAL | SILVER | SILVER | BLASTX | 823 | 824 | 100 | 98,54 | 824 | AAD11750.1 | Ag(+)-translocating P-type ATPase SilP |
| 16158_plasmid_0 | *Phytobacter ursingii* | Pu-PT4b | 4 | silA | S33639_KC:i:4566016 | 12198 | 15341 | - | Cu(+)/Ag(+) efflux RND transport | plus | STRESS | METAL | COPPER/SILVER | COPPER/SILVER | BLASTX | 1048 | 1048 | 100 | 99,14 | 1048 | AAD11749.1 | Cu(+)/Ag(+) efflux RND transporter permease subunit SilA |
| 16158_plasmid_0 | *Phytobacter ursingii* | Pu-PT4b | 4 | silB | S33639_KC:i:4566016 | 15355 | 16644 | - | Cu(+)/Ag(+) efflux RND transport | plus | STRESS | METAL | COPPER/SILVER | COPPER/SILVER | BLASTX | 430 | 430 | 100 | 96,05 | 430 | AAD11748.1 | Cu(+)/Ag(+) efflux RND transporter periplasmic adaptor subunit Si |
| 16158_plasmid_0 | *Phytobacter ursingii* | Pu-PT4b | 4 | silF | S33639_KC:i:4566016 | 16761 | 17111 | - | Cu(+)/Ag(+) efflux RND transport | plus | STRESS | METAL | COPPER/SILVER | COPPER/SILVER | BLASTX | 117 | 117 | 100 | 96,58 | 117 | KGL71342.1 | Cu(+)/Ag(+) efflux RND transporter periplasmic metallochaperone |
| 16158_plasmid_0 | *Phytobacter ursingii* | Pu-PT4b | 4 | silC | S33639_KC:i:4566016 | 17144 | 18526 | - | Cu(+)/Ag(+) efflux RND transport | plus | STRESS | METAL | COPPER/SILVER | COPPER/SILVER | BLASTX | 461 | 461 | 100 | 96,96 | 461 | SPD-PT96884.1 | Cu(+)/Ag(+) efflux RND transporter outer membrane channel SilC |
| 16158_plasmid_0 | *Phytobacter ursingii* | Pu-PT4b | 4 | silR | S33639_KC:i:4566016 | 18715 | 19392 | + | copper/silver response regulator | plus | STRESS | METAL | COPPER/SILVER | COPPER/SILVER | BLASTX | 226 | 226 | 100 | 97,79 | 226 | SPD-PT96883.1 | copper/silver response regulator transcription factor SilR |
| 16158_plasmid_0 | *Phytobacter ursingii* | Pu-PT4b | 4 | silS | S33639_KC:i:4566016 | 19388 | 20842 | + | copper/silver sensor histidine kin | plus | STRESS | METAL | COPPER/SILVER | COPPER/SILVER | BLASTX | 485 | 491 | 98,78 | 98,14 | 485 | SPD-PT96882.1 | copper/silver sensor histidine kinase SilS |
| 16158_plasmid_0 | *Phytobacter ursingii* | Pu-PT4b | 4 | arsR | S33707_KC:i:2770646 | 276 | 626 | + | As(III)-sensing metalloregulatory | plus | STRESS | METAL | ARSENIC | ARSENIC | EXACTX | 117 | 117 | 100 | 100 | 117 | AAB09624.1 | As(III)-sensing metalloregulatory transcriptional repressor ArsR |
| 16158_plasmid_0 | *Phytobacter ursingii* | Pu-PT4b | 4 | arsD | S33707_KC:i:2770646 | 677 | 1036 | + | arsenite efflux transporter metall | plus | STRESS | METAL | ARSENIC | ARSENITE | BLASTX | 120 | 120 | 100 | 98,33 | 120 | AAB09625.1 | arsenite efflux transporter metallochaperone ArsD |
| 16158_plasmid_0 | *Phytobacter ursingii* | Pu-PT4b | 4 | arsA | S33707_KC:i:2770646 | 1057 | 2805 | + | arsenite efflux transporter ATPas | plus | STRESS | METAL | ARSENIC | ARSENITE | BLASTX | 583 | 583 | 100 | 99,14 | 583 | AAB09626.1 | arsenite efflux transporter ATPase subunit ArsA |
| 16158_plasmid_0 | *Phytobacter ursingii* | Pu-PT4b | 4 | arsB | S33707_KC:i:2770646 | 2857 | 4143 | + | arsenite efflux transporter membr | plus | STRESS | METAL | ARSENIC | ARSENITE | BLASTX | 429 | 429 | 100 | 98,37 | 429 | BAA24823.1 | arsenite efflux transporter membrane subunit ArsB |
| 16158_plasmid_0 | *Phytobacter ursingii* | Pu-PT4b | 4 | arsC | S33707_KC:i:2770646 | 4159 | 4581 | + | glutaredoxin-dependent arsenate | plus | STRESS | METAL | ARSENIC | ARSENATE | BLASTX | 141 | 141 | 100 | 99,29 | 141 | AAB09628.1 | glutaredoxin-dependent arsenate reductase |
| 16158_plasmid_0 | *Phytobacter ursingii* | Pu-PT4b | 4 | ant(2'')-Ia | S35080_KC:i:1112766 | 5000 | 5530 | + | aminoglycoside nucleotidyltransf | core | AMR | AMR | AMINOGLYCOSIDE | GENTAMICIN/KANA | EXACTX | 177 | 177 | 100 | 100 | 177 | WP_000381802. | aminoglycoside nucleotidyltransferase ANT(2'')-Ia |
| 16158_plasmid_0 | *Phytobacter ursingii* | Pu-PT4b | 4 | aadA2 | S35080_KC:i:1112766 | 5591 | 6379 | + | ANT(3'')-Ia family aminoglycosid | core | AMR | AMR | AMINOGLYCOSIDE | STREPTOMYCIN | EXACTX | 263 | 263 | 100 | 100 | 263 | WP_001261740. | ANT(3'')-Ia family aminoglycoside nucleotidyltransferase AadA2 |
| 16158_plasmid_0 | *Phytobacter ursingii* | Pu-PT4b | 4 | qnrA1 | S362385_KC:i:683210 | 1462 | 2115 | - | quinolone resistance pentapeptid | core | AMR | AMR | QUINOLONE | QUINOLONE | ALLELEX | 218 | 218 | 100 | 100 | 218 | WP_012579084. | quinolone resistance pentapeptide repeat protein QnrA1 |
| 16158_plasmid_0 | *Phytobacter ursingii* | Pu-PT4b | 4 | sul1 | S8268_KC:i:338953 | 28 | 864 | - | sulfonamide-resistant dihydropte | core | AMR | AMR | SULFONAMIDE | SULFONAMIDE | EXACTX | 279 | 279 | 100 | 100 | 279 | WP_000259031. | sulfonamide-resistant dihydropteroate synthase Sul1 |
| 16158_plasmid_0 | *Phytobacter ursingii* | Pu-PT4b | 4 | qacE | S8268_KC:i:338953 | 861 | 1133 | - | quaternary ammonium compoun | core | STRESS | BIOCIDE | QUATERNARY AMM | QUATERNARY AMM | PARTIAL_CO | 91 | 115 | 79,13 | 100 | 91 | WP_000679427. | quaternary ammonium compound efflux SMR transporter QacE d |
| 16158_plasmid_Unbinned | *Phytobacter ursingii* | Pu-PT4b | 16 | aph(3')-Ia | S25407_KC:i:2415538 | 181 | 993 | + | aminoglycoside O-phosphotransf | core | AMR | AMR | AMINOGLYCOSIDE | KANAMYCIN | EXACTX | 271 | 271 | 100 | 100 | 271 | WP_012695470. | aminoglycoside O-phosphotransferase APH(3')-Ia |
| 16294_chromosome | *Phytobacter ursingii* | Pu-PT2 | | fieF | S172833_KC:i:15896360 | 74282 | 75154 | + | CDF family cation-efflux transpor | plus | STRESS | METAL | NA | NA | BLASTX | 291 | 300 | 97 | 87,97 | 291 | BAB89353.1 | CDF family cation-efflux transporter FieF |
| 16294_chromosome | *Phytobacter ursingii* | Pu-PT2 | | oqxA | S34517_KC:i:5250413 | 19891 | 21063 | + | multidrug efflux RND transporter | core | AMR | AMR | PHENICOL/QUINOL | PHENICOL/QUINOL | BLASTX | 391 | 391 | 100 | 90,79 | 391 | WP_002914189. | multidrug efflux RND transporter periplasmic adaptor subunit Oqx |
| 16294_chromosome | *Phytobacter ursingii* | Pu-PT2 | | oqxB | S34517_KC:i:5250413 | 21090 | 24239 | + | multidrug efflux RND transporter | core | AMR | AMR | PHENICOL/QUINOL | PHENICOL/QUINOL | BLASTX | 1050 | 1050 | 100 | 97,24 | 1050 | WP_004174783. | multidrug efflux RND transporter permease subunit OqxB5 |
| 16294_chromosome | *Phytobacter ursingii* | Pu-PT2 | | arsC | S34517_KC:i:5250413 | 51586 | 52008 | - | glutaredoxin-dependent arsenate | plus | STRESS | METAL | ARSENIC | ARSENATE | BLASTX | 141 | 141 | 100 | 95,04 | 141 | BAA24824.1 | glutaredoxin-dependent arsenate reductase |
| 16294_chromosome | *Phytobacter ursingii* | Pu-PT2 | | arsA | S399521_KC:i:328974 | 768 | 2513 | - | arsenite efflux transporter ATPas | plus | STRESS | METAL | ARSENIC | ARSENITE | BLASTX | 582 | 583 | 99,83 | 93,99 | 582 | BAA24822.1 | arsenite efflux transporter ATPase subunit ArsA |
| 16294_chromosome | *Phytobacter ursingii* | Pu-PT2 | | arsD | S399521_KC:i:328974 | 2534 | 2893 | - | arsenite efflux transporter metall | plus | STRESS | METAL | ARSENIC | ARSENITE | BLASTX | 120 | 120 | 100 | 91,67 | 120 | AAB09625.1 | arsenite efflux transporter metallochaperone ArsD |
| 16294_chromosome | *Phytobacter ursingii* | Pu-PT2 | | arsR | S399521_KC:i:328974 | 2944 | 3291 | - | As(III)-sensing metalloregulatory | plus | STRESS | METAL | ARSENIC | ARSENIC | BLASTX | 116 | 116 | 100 | 88,79 | 116 | AET17094.1 | As(III)-sensing metalloregulatory transcriptional repressor ArsR |
| 16294_plasmid_0 | *Phytobacter ursingii* | Pu-PT2 | 2 | arsB | S161501_KC:i:2955056 | 1 | 714 | - | arsenite efflux transporter membr | plus | STRESS | METAL | ARSENIC | ARSENITE | PARTIAL_CO | 238 | 429 | 55,48 | 98,32 | 238 | BAA24823.1 | arsenite efflux transporter membrane subunit ArsB |
| 16294_plasmid_0 | *Phytobacter ursingii* | Pu-PT2 | 2 | arsA | S161501_KC:i:2955056 | 766 | 2514 | - | arsenite efflux transporter ATPas | plus | STRESS | METAL | ARSENIC | ARSENITE | BLASTX | 583 | 583 | 100 | 98,97 | 583 | AAB09626.1 | arsenite efflux transporter ATPase subunit ArsA |
| 16294_plasmid_0 | *Phytobacter ursingii* | Pu-PT2 | 2 | arsD | S161501_KC:i:2955056 | 2535 | 2894 | - | arsenite efflux transporter metall | plus | STRESS | METAL | ARSENIC | ARSENITE | BLASTX | 120 | 120 | 100 | 98,33 | 120 | AAB09625.1 | arsenite efflux transporter metallochaperone ArsD |
| 16294_plasmid_0 | *Phytobacter ursingii* | Pu-PT2 | 2 | arsR | S161501_KC:i:2955056 | 2945 | 3295 | - | As(III)-sensing metalloregulatory | plus | STRESS | METAL | ARSENIC | ARSENIC | EXACTX | 117 | 117 | 100 | 100 | 117 | AAB09624.1 | As(III)-sensing metalloregulatory transcriptional repressor ArsR |
| 16294_plasmid_0 | *Phytobacter ursingii* | Pu-PT2 | 2 | silS | S172673_KC:i:6044441 | 21920 | 23389 | - | copper/silver sensor histidine kin | plus | STRESS | METAL | COPPER/SILVER | COPPER/SILVER | BLASTX | 490 | 491 | 99,8 | 98,98 | 490 | SPD-PT96882.1 | copper/silver sensor histidine kinase SilS |
| 16294_plasmid_0 | *Phytobacter ursingii* | Pu-PT2 | 2 | silR | S172673_KC:i:6044441 | 23385 | 24062 | - | copper/silver response regulator | plus | STRESS | METAL | COPPER/SILVER | COPPER/SILVER | BLASTX | 226 | 226 | 100 | 97,79 | 226 | SPD-PT96883.1 | copper/silver response regulator transcription factor SilR |
| 16294_plasmid_0 | *Phytobacter ursingii* | Pu-PT2 | 2 | silC | S172673_KC:i:6044441 | 24252 | 25634 | + | Cu(+)/Ag(+) efflux RND transport | plus | STRESS | METAL | COPPER/SILVER | COPPER/SILVER | BLASTX | 461 | 461 | 100 | 96,75 | 461 | SPD-PT96884.1 | Cu(+)/Ag(+) efflux RND transporter outer membrane channel SilC |
| 16294_plasmid_0 | *Phytobacter ursingii* | Pu-PT2 | 2 | silF | S172673_KC:i:6044441 | 25667 | 26017 | + | Cu(+)/Ag(+) efflux RND transport | plus | STRESS | METAL | COPPER/SILVER | COPPER/SILVER | BLASTX | 117 | 117 | 100 | 96,58 | 117 | KGL71342.1 | Cu(+)/Ag(+) efflux RND transporter periplasmic metallochaperone |
| 16294_plasmid_0 | *Phytobacter ursingii* | Pu-PT2 | 2 | silB | S172673_KC:i:6044441 | 26134 | 27423 | + | Cu(+)/Ag(+) efflux RND transport | plus | STRESS | METAL | COPPER/SILVER | COPPER/SILVER | BLASTX | 430 | 430 | 100 | 96,05 | 430 | AAD11748.1 | Cu(+)/Ag(+) efflux RND transporter periplasmic adaptor subunit Si |
| 16294_plasmid_0 | *Phytobacter ursingii* | Pu-PT2 | 2 | silA | S172673_KC:i:6044441 | 27437 | 30580 | + | Cu(+)/Ag(+) efflux RND transport | plus | STRESS | METAL | COPPER/SILVER | COPPER/SILVER | BLASTX | 1048 | 1048 | 100 | 99,14 | 1048 | AAD11749.1 | Cu(+)/Ag(+) efflux RND transporter permease subunit SilA |
| 16294_plasmid_0 | *Phytobacter ursingii* | Pu-PT2 | 2 | silP | S172673_KC:i:6044441 | 31208 | 33676 | + | Ag(+)-translocating P-type ATPas | plus | STRESS | METAL | SILVER | SILVER | BLASTX | 823 | 824 | 100 | 97,21 | 824 | AAD11750.1 | Ag(+)-translocating P-type ATPase SilP |
| 16294_plasmid_0 | *Phytobacter ursingii* | Pu-PT2 | 2 | pcoA | S172673_KC:i:6044441 | 35661 | 37475 | + | multicopper oxidase PcoA | plus | STRESS | METAL | COPPER | COPPER | EXACTX | 605 | 605 | 100 | 100 | 605 | CAA58525.1 | multicopper oxidase PcoA |
| 16294_plasmid_0 | *Phytobacter ursingii* | Pu-PT2 | 2 | pcoB | S172673_KC:i:6044441 | 37484 | 38371 | + | copper-binding protein PcoB | plus | STRESS | METAL | COPPER | COPPER | BLASTX | 296 | 296 | 100 | 99,66 | 296 | CAA58526.1 | copper-binding protein PcoB |
| 16294_plasmid_0 | *Phytobacter ursingii* | Pu-PT2 | 2 | pcoC | S172673_KC:i:6044441 | 38414 | 38791 | + | copper resistance system metall | plus | STRESS | METAL | COPPER | COPPER | EXACTX | 126 | 126 | 100 | 100 | 126 | CAA58527.1 | copper resistance system metallochaperone PcoC |
| 16294_plasmid_0 | *Phytobacter ursingii* | Pu-PT2 | 2 | pcoD | S172673_KC:i:6044441 | 38799 | 39725 | + | copper resistance inner membra | plus | STRESS | METAL | COPPER | COPPER | EXACTX | 309 | 309 | 100 | 100 | 309 | CAA58528.1 | copper resistance inner membrane protein PcoD |
| 16294_plasmid_0 | *Phytobacter ursingii* | Pu-PT2 | 2 | pcoR | S172673_KC:i:6044441 | 39783 | 40460 | + | copper response regulator transc | plus | STRESS | METAL | COPPER | COPPER | EXACTX | 226 | 226 | 100 | 100 | 226 | CAA58529.1 | copper response regulator transcription factor PcoR |
| 16294_plasmid_0 | *Phytobacter ursingii* | Pu-PT2 | 2 | pcoS | S172673_KC:i:6044441 | 40460 | 41857 | + | copper resistance membrane spa | plus | STRESS | METAL | COPPER | COPPER | BLASTX | 466 | 466 | 100 | 98,71 | 466 | CAA58530.1 | copper resistance membrane spanning protein PcoS |
| 16294_plasmid_0 | *Phytobacter ursingii* | Pu-PT2 | 2 | ncrA | S56385_KC:i:2606392 | 8605 | 9900 | + | Metal Resistance | plus | STRESS | METAL | NICKEL | NICKEL | EXACTX | 432 | 432 | 100 | 100 | 432 | ABF61434.1 | Metal Resistance |
| 16294_plasmid_0 | *Phytobacter ursingii* | Pu-PT2 | 2 | ncrB | S56385_KC:i:2606392 | 10009 | 10275 | + | nickel-sensing transcriptional rep | plus | STRESS | METAL | NICKEL | NICKEL | EXACTX | 89 | 89 | 100 | 100 | 89 | ABF61435.1 | nickel-sensing transcriptional repressor NcrB |
| 16294_plasmid_0 | *Phytobacter ursingii* | Pu-PT2 | 2 | ncrC | S56385_KC:i:2606392 | 10291 | 11418 | + | Ni(II)/Co(II) efflux transporter per | plus | STRESS | METAL | COPPER/NICKEL | COPPER/NICKEL | EXACTX | 376 | 376 | 100 | 100 | 376 | ADF64798.1 | Ni(II)/Co(II) efflux transporter permease subunit NcrC |
| 16294_plasmid_0 | *Phytobacter ursingii* | Pu-PT2 | 2 | ncrY | S56385_KC:i:2606392 | 11583 | 12002 | + | nickel resistance OB fold protein | plus | STRESS | METAL | NICKEL | NICKEL | EXACTX | 140 | 140 | 100 | 100 | 140 | ABF61437.1 | nickel resistance OB fold protein NcrY |
| 16294_plasmid_0 | *Phytobacter ursingii* | Pu-PT2 | 2 | merR | S57031_KC:i:2900975 | 5098 | 5529 | - | mercury resistance transcriptiona | plus | STRESS | METAL | MERCURY | MERCURY | BLASTX | 144 | 144 | 100 | 94,44 | 144 | AAC38229.1 | mercury resistance transcriptional regulator MerR |
| 16294_plasmid_0 | *Phytobacter ursingii* | Pu-PT2 | 2 | merT | S57031_KC:i:2900975 | 5601 | 5948 | + | mercuric transport protein MerT | plus | STRESS | METAL | MERCURY | MERCURY | BLASTX | 116 | 116 | 100 | 93,97 | 116 | AAA98222.1 | mercuric transport protein MerT |
| 16294_plasmid_0 | *Phytobacter ursingii* | Pu-PT2 | 2 | merP | S57031_KC:i:2900975 | 5967 | 6236 | + | mercury resistance system peripl | plus | STRESS | METAL | MERCURY | MERCURY | BLASTX | 90 | 91 | 98,9 | 93,33 | 90 | AAA98223.1 | mercury resistance system periplasmic binding protein MerP |
| 16294_plasmid_0 | *Phytobacter ursingii* | Pu-PT2 | 2 | merF | S57031_KC:i:2900975 | 6245 | 6487 | + | mercury resistance system trans | plus | STRESS | METAL | MERCURY | MERCURY | EXACTX | 81 | 81 | 100 | 100 | 81 | ABA25986.1 | mercury resistance system transport protein MerF |
| 16294_plasmid_0 | *Phytobacter ursingii* | Pu-PT2 | 2 | merD | S57031_KC:i:2900975 | 8150 | 8512 | + | mercury resistance co-regulator | plus | STRESS | METAL | MERCURY | MERCURY | BLASTX | 121 | 121 | 100 | 98,35 | 121 | AAC38221.1 | mercury resistance co-regulator MerD |
| 16294_plasmid_0 | *Phytobacter ursingii* | Pu-PT2 | 2 | merE | S57031_KC:i:2900975 | 8512 | 8745 | + | broad-spectrum mercury transpo | plus | STRESS | METAL | MERCURY | MERCURY | EXACTX | 78 | 78 | 100 | 100 | 78 | AAC38236.1 | broad-spectrum mercury transporter MerE |
| 16294_plasmid_0 | *Phytobacter ursingii* | Pu-PT2 | 2 | arsC | S57031_KC:i:2900975 | 18061 | 18483 | - | glutaredoxin-dependent arsenate | plus | STRESS | METAL | ARSENIC | ARSENATE | BLASTX | 141 | 141 | 100 | 99,29 | 141 | AAB09628.1 | glutaredoxin-dependent arsenate reductase |
| 16346_chromosome | *Phytobacter diazotrophicus* | PD-PT2 | | ncrA | S12993_KC:i:13855734 | 144385 | 145680 | + | Metal Resistance | plus | STRESS | METAL | NICKEL | NICKEL | EXACTX | 432 | 432 | 100 | 100 | 432 | ABF61434.1 | Metal Resistance |
| 16346_chromosome | *Phytobacter diazotrophicus* | PD-PT2 | | ncrB | S12993_KC:i:13855734 | 145789 | 146055 | + | nickel-sensing transcriptional rep | plus | STRESS | METAL | NICKEL | NICKEL | EXACTX | 89 | 89 | 100 | 100 | 89 | ABF61435.1 | nickel-sensing transcriptional repressor NcrB |
| 16346_chromosome | *Phytobacter diazotrophicus* | PD-PT2 | | ncrC | S12993_KC:i:13855734 | 146071 | 147198 | + | Ni(II)/Co(II) efflux transporter per | plus | STRESS | METAL | COPPER/NICKEL | COPPER/NICKEL | EXACTX | 376 | 376 | 100 | 100 | 376 | ADF64798.1 | Ni(II)/Co(II) efflux transporter permease subunit NcrC |
| 16346_chromosome | *Phytobacter diazotrophicus* | PD-PT2 | | ncrY | S12993_KC:i:13855734 | 147363 | 147782 | + | nickel resistance OB fold protein | plus | STRESS | METAL | NICKEL | NICKEL | EXACTX | 140 | 140 | 100 | 100 | 140 | ABF61437.1 | nickel resistance OB fold protein NcrY |
| 16346_chromosome | *Phytobacter diazotrophicus* | PD-PT2 | | arsC | S13039_KC:i:6309892 | 41403 | 41825 | + | glutaredoxin-dependent arsenate | plus | STRESS | METAL | ARSENIC | ARSENATE | BLASTX | 141 | 141 | 100 | 92,2 | 141 | BAA24824.1 | glutaredoxin-dependent arsenate reductase |
| 16346_chromosome | *Phytobacter diazotrophicus* | PD-PT2 | | oqxB | S16385_KC:i:19159545 | 23853 | 27002 | - | multidrug efflux RND transporter | core | AMR | AMR | PHENICOL/QUINOL | PHENICOL/QUINOL | BLASTX | 1050 | 1050 | 100 | 97,05 | 1050 | WP_004174783. | multidrug efflux RND transporter permease subunit OqxB5 |
| 16346_chromosome | *Phytobacter diazotrophicus* | PD-PT2 | | oqxA | S16385_KC:i:19159545 | 27029 | 28201 | - | multidrug efflux RND transporter | core | AMR | AMR | PHENICOL/QUINOL | PHENICOL/QUINOL | BLASTX | 391 | 391 | 100 | 90,54 | 391 | WP_002914189. | multidrug efflux RND transporter periplasmic adaptor subunit Oqx |
| 16346_chromosome | *Phytobacter diazotrophicus* | PD-PT2 | | pcoS | S16941_KC:i:2301461 | 1180 | 2577 | - | copper resistance membrane spa | plus | STRESS | METAL | COPPER | COPPER | BLASTX | 466 | 466 | 100 | 98,71 | 466 | CAA58530.1 | copper resistance membrane spanning protein PcoS |
| 16346_chromosome | *Phytobacter diazotrophicus* | PD-PT2 | | pcoR | S16941_KC:i:2301461 | 2577 | 3254 | - | copper response regulator transc | plus | STRESS | METAL | COPPER | COPPER | EXACTX | 226 | 226 | 100 | 100 | 226 | CAA58529.1 | copper response regulator transcription factor PcoR |
| 16346_chromosome | *Phytobacter diazotrophicus* | PD-PT2 | | pcoD | S16941_KC:i:2301461 | 3312 | 4238 | - | copper resistance inner membra | plus | STRESS | METAL | COPPER | COPPER | EXACTX | 309 | 309 | 100 | 100 | 309 | CAA58528.1 | copper resistance inner membrane protein PcoD |
| 16346_chromosome | *Phytobacter diazotrophicus* | PD-PT2 | | pcoC | S16941_KC:i:2301461 | 4246 | 4623 | - | copper resistance system metall | plus | STRESS | METAL | COPPER | COPPER | EXACTX | 126 | 126 | 100 | 100 | 126 | CAA58527.1 | copper resistance system metallochaperone PcoC |
| 16346_chromosome | *Phytobacter diazotrophicus* | PD-PT2 | | pcoB | S16941_KC:i:2301461 | 4666 | 5553 | - | copper-binding protein PcoB | plus | STRESS | METAL | COPPER | COPPER | BLASTX | 296 | 296 | 100 | 99,66 | 296 | CAA58526.1 | copper-binding protein PcoB |
| 16346_chromosome | *Phytobacter diazotrophicus* | PD-PT2 | | pcoA | S16941_KC:i:2301461 | 5562 | 7376 | - | multicopper oxidase PcoA | plus | STRESS | METAL | COPPER | COPPER | EXACTX | 605 | 605 | 100 | 100 | 605 | CAA58525.1 | multicopper oxidase PcoA |
| 16346_chromosome | *Phytobacter diazotrophicus* | PD-PT2 | | silP | S16941_KC:i:2301461 | 9361 | 11835 | - | Ag(+)-translocating P-type ATPas | plus | STRESS | METAL | SILVER | SILVER | BLASTX | 825 | 824 | 100 | 96,37 | 826 | AAD11750.1 | Ag(+)-translocating P-type ATPase SilP |
| 16346_chromosome | *Phytobacter diazotrophicus* | PD-PT2 | | silA | S16941_KC:i:2301461 | 12463 | 15606 | - | Cu(+)/Ag(+) efflux RND transport | plus | STRESS | METAL | COPPER/SILVER | COPPER/SILVER | BLASTX | 1048 | 1048 | 100 | 99,24 | 1048 | AAD11749.1 | Cu(+)/Ag(+) efflux RND transporter permease subunit SilA |
| 16346_chromosome | *Phytobacter diazotrophicus* | PD-PT2 | | silB | S16941_KC:i:2301461 | 15620 | 16909 | - | Cu(+)/Ag(+) efflux RND transport | plus | STRESS | METAL | COPPER/SILVER | COPPER/SILVER | BLASTX | 430 | 430 | 100 | 96,98 | 430 | AAD11748.1 | Cu(+)/Ag(+) efflux RND transporter periplasmic adaptor subunit Si |
| 16346_chromosome | *Phytobacter diazotrophicus* | PD-PT2 | | silF | S16941_KC:i:2301461 | 17026 | 17376 | - | Cu(+)/Ag(+) efflux RND transport | plus | STRESS | METAL | COPPER/SILVER | COPPER/SILVER | BLASTX | 117 | 117 | 100 | 98,29 | 117 | KGL71342.1 | Cu(+)/Ag(+) efflux RND transporter periplasmic metallochaperone |
| 16346_chromosome | *Phytobacter diazotrophicus* | PD-PT2 | | silC | S16941_KC:i:2301461 | 17408 | 18790 | - | Cu(+)/Ag(+) efflux RND transport | plus | STRESS | METAL | COPPER/SILVER | COPPER/SILVER | EXACTX | 461 | 461 | 100 | 100 | 461 | SPD-PT96884.1 | Cu(+)/Ag(+) efflux RND transporter outer membrane channel SilC |
| 16346_chromosome | *Phytobacter diazotrophicus* | PD-PT2 | | silR | S16941_KC:i:2301461 | 18980 | 19657 | + | copper/silver response regulator | plus | STRESS | METAL | COPPER/SILVER | COPPER/SILVER | EXACTX | 226 | 226 | 100 | 100 | 226 | SPD-PT96883.1 | copper/silver response regulator transcription factor SilR |
| 16346_chromosome | *Phytobacter diazotrophicus* | PD-PT2 | | silS | S16941_KC:i:2301461 | 19653 | 21125 | + | copper/silver sensor histidine kin | plus | STRESS | METAL | COPPER/SILVER | COPPER/SILVER | BLASTX | 491 | 491 | 100 | 99,19 | 491 | SPD-PT96882.1 | copper/silver sensor histidine kinase SilS |
| 16346_chromosome | *Phytobacter diazotrophicus* | PD-PT2 | | silE | S16941_KC:i:2301461 | 21379 | 21807 | + | silver-binding protein SilE | plus | STRESS | METAL | SILVER | SILVER | BLASTX | 143 | 143 | 100 | 92,31 | 143 | AAD11743.1 | silver-binding protein SilE |
| 16346_chromosome | *Phytobacter diazotrophicus* | PD-PT2 | | fieF | S20880_KC:i:17187259 | 66655 | 67530 | - | CDF family cation-efflux transpor | plus | STRESS | METAL | NA | NA | BLASTX | 292 | 300 | 97,33 | 88,36 | 292 | BAE77395.1 | CDF family cation-efflux transporter FieF |
| 16346_plasmid_Isolated_12 | *Phytobacter diazotrophicus* | PD-PT2 | 33 | merA | S760999_KC:i:2220 | 1 | 1026 | + | mercury(II) reductase | plus | STRESS | METAL | MERCURY | MERCURY | PARTIAL_CO | 342 | 561 | 60,96 | 95,61 | 342 | AAC38220.1 | mercury(II) reductase |
| 16346_plasmid_Isolated_20 | *Phytobacter diazotrophicus* | PD-PT2 | 17 | arsD | S372949_KC:i:1550 | 79 | 438 | - | arsenite efflux transporter metall | plus | STRESS | METAL | ARSENIC | ARSENITE | BLASTX | 120 | 120 | 100 | 95,83 | 120 | AAB09625.1 | arsenite efflux transporter metallochaperone ArsD |
| 16346_plasmid_Isolated_20 | *Phytobacter diazotrophicus* | PD-PT2 | 17 | arsR | S372949_KC:i:1550 | 489 | 839 | - | As(III)-sensing metalloregulatory | plus | STRESS | METAL | ARSENIC | ARSENIC | EXACTX | 117 | 117 | 100 | 100 | 117 | AAB09624.1 | As(III)-sensing metalloregulatory transcriptional repressor ArsR |
| 16346_plasmid_Isolated_26 | *Phytobacter diazotrophicus* | PD-PT2 | 17 | merR | S416142_KC:i:6331 | 850 | 1281 | - | mercury resistance transcriptiona | plus | STRESS | METAL | MERCURY | MERCURY | BLASTX | 144 | 144 | 100 | 94,44 | 144 | AAC38229.1 | mercury resistance transcriptional regulator MerR |
| 16346_plasmid_Isolated_26 | *Phytobacter diazotrophicus* | PD-PT2 | 17 | merT | S416142_KC:i:6331 | 1353 | 1700 | + | mercuric transport protein MerT | plus | STRESS | METAL | MERCURY | MERCURY | BLASTX | 116 | 116 | 100 | 93,97 | 116 | AAA98222.1 | mercuric transport protein MerT |
| 16346_plasmid_Isolated_26 | *Phytobacter diazotrophicus* | PD-PT2 | 17 | merP | S416142_KC:i:6331 | 1719 | 1988 | + | mercury resistance system peripl | plus | STRESS | METAL | MERCURY | MERCURY | BLASTX | 90 | 91 | 98,9 | 93,33 | 90 | AAA98223.1 | mercury resistance system periplasmic binding protein MerP |
| 16346_plasmid_Isolated_26 | *Phytobacter diazotrophicus* | PD-PT2 | 17 | merF | S416142_KC:i:6331 | 1997 | 2239 | + | mercury resistance system trans | plus | STRESS | METAL | MERCURY | MERCURY | EXACTX | 81 | 81 | 100 | 100 | 81 | ABA25986.1 | mercury resistance system transport protein MerF |
| 16510_chromosome | *Phytobacter diazotrophicus* | PD-PT1 | | silS | contig_1 | 2062378 | 2063847 | - | copper/silver sensor histidine kin | plus | STRESS | METAL | COPPER/SILVER | COPPER/SILVER | BLASTX | 490 | 491 | 99,8 | 98,78 | 490 | SPD-PT96882.1 | copper/silver sensor histidine kinase SilS |
| 16510_chromosome | *Phytobacter diazotrophicus* | PD-PT1 | | silR | contig_1 | 2063843 | 2064520 | - | copper/silver response regulator | plus | STRESS | METAL | COPPER/SILVER | COPPER/SILVER | BLASTX | 226 | 226 | 100 | 97,79 | 226 | SPD-PT96883.1 | copper/silver response regulator transcription factor SilR |
| 16510_chromosome | *Phytobacter diazotrophicus* | PD-PT1 | | silC | contig_1 | 2064710 | 2066092 | + | Cu(+)/Ag(+) efflux RND transport | plus | STRESS | METAL | COPPER/SILVER | COPPER/SILVER | BLASTX | 461 | 461 | 100 | 96,96 | 461 | SPD-PT96884.1 | Cu(+)/Ag(+) efflux RND transporter outer membrane channel SilC |
| 16510_chromosome | *Phytobacter diazotrophicus* | PD-PT1 | | silF | contig_1 | 2066125 | 2066475 | + | Cu(+)/Ag(+) efflux RND transport | plus | STRESS | METAL | COPPER/SILVER | COPPER/SILVER | BLASTX | 117 | 117 | 100 | 96,58 | 117 | KGL71342.1 | Cu(+)/Ag(+) efflux RND transporter periplasmic metallochaperone |
| 16510_chromosome | *Phytobacter diazotrophicus* | PD-PT1 | | silB | contig_1 | 2066592 | 2067881 | + | Cu(+)/Ag(+) efflux RND transport | plus | STRESS | METAL | COPPER/SILVER | COPPER/SILVER | BLASTX | 430 | 430 | 100 | 96,28 | 430 | AAD11748.1 | Cu(+)/Ag(+) efflux RND transporter periplasmic adaptor subunit Si |
| 16510_chromosome | *Phytobacter diazotrophicus* | PD-PT1 | | silA | contig_1 | 2067895 | 2071038 | + | Cu(+)/Ag(+) efflux RND transport | plus | STRESS | METAL | COPPER/SILVER | COPPER/SILVER | BLASTX | 1048 | 1048 | 100 | 99,33 | 1048 | AAD11749.1 | Cu(+)/Ag(+) efflux RND transporter permease subunit SilA |
| 16510_chromosome | *Phytobacter diazotrophicus* | PD-PT1 | | silP | contig_1 | 2071666 | 2074134 | + | Ag(+)-translocating P-type ATPas | plus | STRESS | METAL | SILVER | SILVER | BLASTX | 823 | 824 | 100 | 98,3 | 824 | AAD11750.1 | Ag(+)-translocating P-type ATPase SilP |
| 16510_chromosome | *Phytobacter diazotrophicus* | PD-PT1 | | pcoA | contig_1 | 2076119 | 2077933 | + | multicopper oxidase PcoA | plus | STRESS | METAL | COPPER | COPPER | EXACTX | 605 | 605 | 100 | 100 | 605 | CAA58525.1 | multicopper oxidase PcoA |

| | | | | | | | | | | | | | | | | | | | | | | |
|---|---|---|---|---|---|---|---|---|---|---|---|---|---|---|---|---|---|---|---|---|---|---|
| 16510_chromosome | *Phytobacter diazotrophicus* | PD-PT1 | | pcoB | contig_1 | 2077942 | 2078829 | + | copper-binding protein PcoB | plus | STRESS | METAL | COPPER | COPPER | EXACTX | 296 | 296 | 100 | 100 | 296 | CAA58526.1 | copper-binding protein PcoB |
| 16510_chromosome | *Phytobacter diazotrophicus* | PD-PT1 | | pcoC | contig_1 | 2078872 | 2079249 | + | copper resistance system metallo | plus | STRESS | METAL | COPPER | COPPER | EXACTX | 126 | 126 | 100 | 100 | 126 | CAA58527.1 | copper resistance system metallochaperone PcoC |
| 16510_chromosome | *Phytobacter diazotrophicus* | PD-PT1 | | pcoD | contig_1 | 2079257 | 2080183 | + | copper resistance inner membran | plus | STRESS | METAL | COPPER | COPPER | BLASTX | 309 | 309 | 100 | 99,68 | 309 | CAA58528.1 | copper resistance inner membrane protein PcoD |
| 16510_chromosome | *Phytobacter diazotrophicus* | PD-PT1 | | pcoR | contig_1 | 2080241 | 2080918 | + | copper response regulator transc | plus | STRESS | METAL | COPPER | COPPER | BLASTX | 226 | 226 | 100 | 99,56 | 226 | CAA58529.1 | copper response regulator transcription factor PcoR |
| 16510_chromosome | *Phytobacter diazotrophicus* | PD-PT1 | | pcoS | contig_1 | 2080918 | 2082315 | + | copper resistance membrane spa | plus | STRESS | METAL | COPPER | COPPER | BLASTX | 466 | 466 | 100 | 98,71 | 466 | CAA58530.1 | copper resistance membrane spanning protein PcoS |
| 16510_chromosome | *Phytobacter diazotrophicus* | PD-PT1 | | arsC | contig_1 | 2520705 | 2521127 | + | glutaredoxin-dependent arsenate | plus | STRESS | METAL | ARSENIC | ARSENATE | BLASTX | 141 | 141 | 100 | 92,2 | 141 | BAA24824.1 | glutaredoxin-dependent arsenate reductase |
| 16510_chromosome | *Phytobacter diazotrophicus* | PD-PT1 | | oqxA | contig_1 | 3253120 | 3254292 | + | multidrug efflux RND transporter | core | AMR | AMR | PHENICOL/QUINOLO | PHENICOL/QUINOL | BLASTX | 391 | 391 | 100 | 90,54 | 391 | WP_002914189. | multidrug efflux RND transporter periplasmic adaptor subunit OqxA |
| 16510_chromosome | *Phytobacter diazotrophicus* | PD-PT1 | | oqxB | contig_1 | 3254319 | 3257468 | + | multidrug efflux RND transporter | core | AMR | AMR | PHENICOL/QUINOLO | PHENICOL/QUINOL | BLASTX | 1050 | 1050 | 100 | 97,05 | 1050 | WP_004174783. | multidrug efflux RND transporter permease subunit OqxB5 |
| 16510_chromosome | *Phytobacter diazotrophicus* | PD-PT1 | | fieF | contig_1 | 5578342 | 5579217 | - | CDF family cation-efflux transpor | plus | STRESS | METAL | NA | NA | BLASTX | 292 | 300 | 97,33 | 88,36 | 292 | BAE77395.1 | CDF family cation-efflux transporter FieF |
| 16510_plasmid_1 | *Phytobacter diazotrophicus* | PD-PT1 | 1 | blaTEM-1 | contig_2 | 17602 | 18459 | + | broad-spectrum class A beta-lacta | core | AMR | AMR | BETA-LACTAM | BETA-LACTAM | ALLELEX | 286 | 286 | 100 | 100 | 286 | WP_000027057. | broad-spectrum class A beta-lactamase TEM-1 |
| 16510_plasmid_1 | *Phytobacter diazotrophicus* | PD-PT1 | 1 | merR | contig_2 | 25058 | 25483 | - | mercury resistance transcriptiona | plus | STRESS | METAL | MERCURY | MERCURY | BLASTX | 142 | 144 | 98,61 | 92,96 | 142 | CAA77320.1 | mercury resistance transcriptional regulator MerR |
| 16510_plasmid_1 | *Phytobacter diazotrophicus* | PD-PT1 | 1 | merT | contig_2 | 25573 | 25917 | + | mercuric transport protein MerT | plus | STRESS | METAL | MERCURY | MERCURY | BLASTX | 115 | 116 | 99,14 | 99,13 | 115 | CAA70196.1 | mercuric transport protein MerT |
| 16510_plasmid_1 | *Phytobacter diazotrophicus* | PD-PT1 | 1 | merA | contig_2 | 26703 | 28385 | + | mercury(II) reductase | plus | STRESS | METAL | MERCURY | MERCURY | BLASTX | 561 | 561 | 100 | 93,05 | 561 | ACU65296.1 | mercury(II) reductase |
| 16510_plasmid_1 | *Phytobacter diazotrophicus* | PD-PT1 | 1 | merD | contig_2 | 28406 | 28768 | + | mercury resistance co-regulator M | plus | STRESS | METAL | MERCURY | MERCURY | BLASTX | 121 | 121 | 100 | 90,08 | 121 | AAC38221.1 | mercury resistance co-regulator MerD |
| 16510_plasmid_1 | *Phytobacter diazotrophicus* | PD-PT1 | 1 | merE | contig_2 | 28768 | 29001 | + | broad-spectrum mercury transpor | plus | STRESS | METAL | MERCURY | MERCURY | BLASTX | 78 | 78 | 100 | 96,15 | 78 | AAC38236.1 | broad-spectrum mercury transporter MerE |
| 16962_chromosome | *Phytobacter diazotrophicus* | PD-PT2 | | silE | contig_1 | 2189540 | 2189968 | - | silver-binding protein SilE | plus | STRESS | METAL | SILVER | SILVER | BLASTX | 143 | 143 | 100 | 92,31 | 143 | AAD11743.1 | silver-binding protein SilE |
| 16962_chromosome | *Phytobacter diazotrophicus* | PD-PT2 | | silS | contig_1 | 2190222 | 2191694 | - | copper/silver sensor histidine kina | plus | STRESS | METAL | COPPER/SILVER | COPPER/SILVER | BLASTX | 491 | 491 | 100 | 99,19 | 491 | SPD-PT96882.1 | copper/silver sensor histidine kinase SilS |
| 16962_chromosome | *Phytobacter diazotrophicus* | PD-PT2 | | silR | contig_1 | 2191690 | 2192367 | - | copper/silver response regulator | plus | STRESS | METAL | COPPER/SILVER | COPPER/SILVER | EXACTX | 226 | 226 | 100 | 100 | 226 | SPD-PT96883.1 | copper/silver response regulator transcription factor SilR |
| 16962_chromosome | *Phytobacter diazotrophicus* | PD-PT2 | | silC | contig_1 | 2192557 | 2193939 | + | Cu(+)/Ag(+) efflux RND transport | plus | STRESS | METAL | COPPER/SILVER | COPPER/SILVER | EXACTX | 461 | 461 | 100 | 100 | 461 | SPD-PT96884.1 | Cu(+)/Ag(+) efflux RND transporter outer membrane channel SilC |
| 16962_chromosome | *Phytobacter diazotrophicus* | PD-PT2 | | silF | contig_1 | 2193971 | 2194321 | + | Cu(+)/Ag(+) efflux RND transport | plus | STRESS | METAL | COPPER/SILVER | COPPER/SILVER | BLASTX | 117 | 117 | 100 | 98,29 | 117 | KGL71342.1 | Cu(+)/Ag(+) efflux RND transporter periplasmic metallochaperone |
| 16962_chromosome | *Phytobacter diazotrophicus* | PD-PT2 | | silB | contig_1 | 2194438 | 2195727 | + | Cu(+)/Ag(+) efflux RND transport | plus | STRESS | METAL | COPPER/SILVER | COPPER/SILVER | BLASTX | 430 | 430 | 100 | 96,98 | 430 | AAD11748.1 | Cu(+)/Ag(+) efflux RND transporter periplasmic adaptor subunit Si |
| 16962_chromosome | *Phytobacter diazotrophicus* | PD-PT2 | | silA | contig_1 | 2195741 | 2198884 | + | Cu(+)/Ag(+) efflux RND transport | plus | STRESS | METAL | COPPER/SILVER | COPPER/SILVER | BLASTX | 1048 | 1048 | 100 | 99,24 | 1048 | AAD11749.1 | Cu(+)/Ag(+) efflux RND transporter permease subunit SilA |
| 16962_chromosome | *Phytobacter diazotrophicus* | PD-PT2 | | silP | contig_1 | 2199512 | 2201986 | + | Ag(+)-translocating P-type ATPas | plus | STRESS | METAL | SILVER | SILVER | BLASTX | 825 | 824 | 100 | 96,37 | 826 | AAD11750.1 | Ag(+)-translocating P-type ATPase SilP |
| 16962_chromosome | *Phytobacter diazotrophicus* | PD-PT2 | | pcoA | contig_1 | 2203971 | 2205785 | + | multicopper oxidase PcoA | plus | STRESS | METAL | COPPER | COPPER | EXACTX | 605 | 605 | 100 | 100 | 605 | CAA58525.1 | multicopper oxidase PcoA |
| 16962_chromosome | *Phytobacter diazotrophicus* | PD-PT2 | | pcoB | contig_1 | 2205794 | 2206681 | + | copper-binding protein PcoB | plus | STRESS | METAL | COPPER | COPPER | BLASTX | 296 | 296 | 100 | 99,66 | 296 | CAA58526.1 | copper-binding protein PcoB |
| 16962_chromosome | *Phytobacter diazotrophicus* | PD-PT2 | | pcoC | contig_1 | 2206724 | 2207101 | + | copper resistance system metallo | plus | STRESS | METAL | COPPER | COPPER | EXACTX | 126 | 126 | 100 | 100 | 126 | CAA58527.1 | copper resistance system metallochaperone PcoC |
| 16962_chromosome | *Phytobacter diazotrophicus* | PD-PT2 | | pcoD | contig_1 | 2207109 | 2208035 | + | copper resistance inner membran | plus | STRESS | METAL | COPPER | COPPER | EXACTX | 309 | 309 | 100 | 100 | 309 | CAA58528.1 | copper resistance inner membrane protein PcoD |
| 16962_chromosome | *Phytobacter diazotrophicus* | PD-PT2 | | pcoR | contig_1 | 2208093 | 2208770 | + | copper response regulator transc | plus | STRESS | METAL | COPPER | COPPER | EXACTX | 226 | 226 | 100 | 100 | 226 | CAA58529.1 | copper response regulator transcription factor PcoR |
| 16962_chromosome | *Phytobacter diazotrophicus* | PD-PT2 | | pcoS | contig_1 | 2208770 | 2210167 | + | copper resistance membrane spa | plus | STRESS | METAL | COPPER | COPPER | BLASTX | 466 | 466 | 100 | 98,71 | 466 | CAA58530.1 | copper resistance membrane spanning protein PcoS |
| 16962_chromosome | *Phytobacter diazotrophicus* | PD-PT2 | | arsC | contig_1 | 2685492 | 2685914 | + | glutaredoxin-dependent arsenate | plus | STRESS | METAL | ARSENIC | ARSENATE | BLASTX | 141 | 141 | 100 | 92,2 | 141 | BAA24824.1 | glutaredoxin-dependent arsenate reductase |
| 16962_chromosome | *Phytobacter diazotrophicus* | PD-PT2 | | ncrY | contig_1 | 2969926 | 2970345 | - | nickel resistance OB fold protein | plus | STRESS | METAL | NICKEL | NICKEL | EXACTX | 140 | 140 | 100 | 100 | 140 | ABF61437.1 | nickel resistance OB fold protein NcrY |
| 16962_chromosome | *Phytobacter diazotrophicus* | PD-PT2 | | ncrC | contig_1 | 2970510 | 2971637 | - | Ni(II)/Co(II) efflux transporter perm | plus | STRESS | METAL | COPPER/NICKEL | COPPER/NICKEL | EXACTX | 376 | 376 | 100 | 100 | 376 | ADF64798.1 | Ni(II)/Co(II) efflux transporter permease subunit NcrC |
| 16962_chromosome | *Phytobacter diazotrophicus* | PD-PT2 | | ncrB | contig_1 | 2971653 | 2971919 | - | nickel-sensing transcriptional rep | plus | STRESS | METAL | NICKEL | NICKEL | EXACTX | 89 | 89 | 100 | 100 | 89 | ABF61435.1 | nickel-sensing transcriptional repressor NcrB |
| 16962_chromosome | *Phytobacter diazotrophicus* | PD-PT2 | | ncrA | contig_1 | 2972028 | 2973323 | - | Metal Resistance | plus | STRESS | METAL | NICKEL | NICKEL | EXACTX | 432 | 432 | 100 | 100 | 432 | ABF61434.1 | Metal Resistance |
| 16962_chromosome | *Phytobacter diazotrophicus* | PD-PT2 | | oqxA | contig_1 | 3482982 | 3484154 | + | multidrug efflux RND transporter | core | AMR | AMR | PHENICOL/QUINOLO | PHENICOL/QUINOL | BLASTX | 391 | 391 | 100 | 90,54 | 391 | WP_002914189. | multidrug efflux RND transporter periplasmic adaptor subunit OqxA |
| 16962_chromosome | *Phytobacter diazotrophicus* | PD-PT2 | | oqxB | contig_1 | 3484181 | 3487330 | + | multidrug efflux RND transporter | core | AMR | AMR | PHENICOL/QUINOLO | PHENICOL/QUINOL | BLASTX | 1050 | 1050 | 100 | 97,05 | 1050 | WP_004174783. | multidrug efflux RND transporter permease subunit OqxB5 |
| 16962_chromosome | *Phytobacter diazotrophicus* | PD-PT2 | | fieF | contig_1 | 5825720 | 5826595 | - | CDF family cation-efflux transpor | plus | STRESS | METAL | NA | NA | BLASTX | 292 | 300 | 97,33 | 88,36 | 292 | BAE77395.1 | CDF family cation-efflux transporter FieF |
| 17102_chromosome | *Phytobacter ursingii* | Pu-PT4b | | fieF | S46335_KC:i:17655418 | 69211 | 70083 | + | CDF family cation-efflux transpor | plus | STRESS | METAL | NA | NA | BLASTX | 291 | 300 | 97 | 87,97 | 291 | BAB89353.1 | CDF family cation-efflux transporter FieF |
| 17102_chromosome | *Phytobacter ursingii* | Pu-PT4b | | clpK | S47651_KC:i:1212111 | 3622 | 6408 | - | heat shock survival AAA family AT | plus | STRESS | HEAT | NA | NA | BLASTX | 929 | 949 | 97,89 | 99,25 | 929 | ASF80763.1 | heat shock survival AAA family ATPase ClpK |
| 17102_chromosome | *Phytobacter ursingii* | Pu-PT4b | | hsp20 | S47651_KC:i:1212111 | 6517 | 7083 | - | small heat shock protein sHSP20 | plus | STRESS | HEAT | NA | NA | EXACTX | 189 | 189 | 100 | 100 | 189 | CDY80020.1 | small heat shock protein sHSP20 |
| 17102_plasmid_0 | *Phytobacter ursingii* | Pu-PT4b | 4 | merE | S39392_KC:i:2192309 | 256 | 489 | - | broad-spectrum mercury transpor | plus | STRESS | METAL | MERCURY | MERCURY | BLASTX | 78 | 78 | 100 | 96,15 | 78 | AAC38236.1 | broad-spectrum mercury transporter MerE |
| 17102_plasmid_0 | *Phytobacter ursingii* | Pu-PT4b | 4 | merD | S39392_KC:i:2192309 | 489 | 851 | - | mercury resistance co-regulator M | plus | STRESS | METAL | MERCURY | MERCURY | BLASTX | 121 | 121 | 100 | 90,08 | 121 | AAC38221.1 | mercury resistance co-regulator MerD |
| 17102_plasmid_0 | *Phytobacter ursingii* | Pu-PT4b | 4 | merA | S39392_KC:i:2192309 | 872 | 2554 | - | mercury(II) reductase | plus | STRESS | METAL | MERCURY | MERCURY | BLASTX | 561 | 561 | 100 | 93,23 | 561 | ACU65296.1 | mercury(II) reductase |
| 17102_plasmid_0 | *Phytobacter ursingii* | Pu-PT4b | 4 | merT | S39392_KC:i:2192309 | 3340 | 3684 | - | mercuric transport protein MerT | plus | STRESS | METAL | MERCURY | MERCURY | BLASTX | 115 | 116 | 99,14 | 99,13 | 115 | CAA70196.1 | mercuric transport protein MerT |
| 17102_plasmid_0 | *Phytobacter ursingii* | Pu-PT4b | 4 | merR | S39392_KC:i:2192309 | 3774 | 4199 | + | mercury resistance transcriptiona | plus | STRESS | METAL | MERCURY | MERCURY | BLASTX | 142 | 144 | 98,61 | 92,96 | 142 | CAA77320.1 | mercury resistance transcriptional regulator MerR |
| 17102_plasmid_0 | *Phytobacter ursingii* | Pu-PT4b | 4 | qacE | S462397_KC:i:514544 | 2 | 274 | + | quaternary ammonium compound | core | STRESS | BIOCIDE | QUATERNARY AMM | QUATERNARY AMM | PARTIAL_CO | 91 | 115 | 79,13 | 100 | 91 | WP_000679427. | quaternary ammonium compound efflux SMR transporter QacE de |
| 17102_plasmid_0 | *Phytobacter ursingii* | Pu-PT4b | 4 | sul1 | S462397_KC:i:514544 | 271 | 1107 | + | sulfonamide-resistant dihydropter | core | AMR | AMR | SULFONAMIDE | SULFONAMIDE | EXACTX | 279 | 279 | 100 | 100 | 279 | WP_000259031. | sulfonamide-resistant dihydropteroate synthase Sul1 |
| 17102_plasmid_0 | *Phytobacter ursingii* | Pu-PT4b | 4 | pcoS | S48083_KC:i:6926335 | 921 | 2318 | - | copper resistance membrane spa | plus | STRESS | METAL | COPPER | COPPER | BLASTX | 466 | 466 | 100 | 98,71 | 466 | CAA58530.1 | copper resistance membrane spanning protein PcoS |
| 17102_plasmid_0 | *Phytobacter ursingii* | Pu-PT4b | 4 | pcoR | S48083_KC:i:6926335 | 2318 | 2995 | - | copper response regulator transc | plus | STRESS | METAL | COPPER | COPPER | EXACTX | 226 | 226 | 100 | 100 | 226 | CAA58529.1 | copper response regulator transcription factor PcoR |
| 17102_plasmid_0 | *Phytobacter ursingii* | Pu-PT4b | 4 | pcoD | S48083_KC:i:6926335 | 3053 | 3979 | - | copper resistance inner membran | plus | STRESS | METAL | COPPER | COPPER | EXACTX | 309 | 309 | 100 | 100 | 309 | CAA58528.1 | copper resistance inner membrane protein PcoD |
| 17102_plasmid_0 | *Phytobacter ursingii* | Pu-PT4b | 4 | pcoC | S48083_KC:i:6926335 | 3987 | 4364 | - | copper resistance system metallo | plus | STRESS | METAL | COPPER | COPPER | EXACTX | 126 | 126 | 100 | 100 | 126 | CAA58527.1 | copper resistance system metallochaperone PcoC |
| 17102_plasmid_0 | *Phytobacter ursingii* | Pu-PT4b | 4 | pcoB | S48083_KC:i:6926335 | 4407 | 5294 | - | copper-binding protein PcoB | plus | STRESS | METAL | COPPER | COPPER | BLASTX | 296 | 296 | 100 | 99,66 | 296 | CAA58526.1 | copper-binding protein PcoB |
| 17102_plasmid_0 | *Phytobacter ursingii* | Pu-PT4b | 4 | pcoA | S48083_KC:i:6926335 | 5303 | 7117 | - | multicopper oxidase PcoA | plus | STRESS | METAL | COPPER | COPPER | EXACTX | 605 | 605 | 100 | 100 | 605 | CAA58525.1 | multicopper oxidase PcoA |
| 17102_plasmid_0 | *Phytobacter ursingii* | Pu-PT4b | 4 | silP | S48083_KC:i:6926335 | 9102 | 11570 | - | Ag(+)-translocating P-type ATPas | plus | STRESS | METAL | SILVER | SILVER | BLASTX | 823 | 824 | 100 | 98,54 | 824 | AAD11750.1 | Ag(+)-translocating P-type ATPase SilP |
| 17102_plasmid_0 | *Phytobacter ursingii* | Pu-PT4b | 4 | silA | S48083_KC:i:6926335 | 12198 | 15341 | - | Cu(+)/Ag(+) efflux RND transport | plus | STRESS | METAL | COPPER/SILVER | COPPER/SILVER | BLASTX | 1048 | 1048 | 100 | 99,14 | 1048 | AAD11749.1 | Cu(+)/Ag(+) efflux RND transporter permease subunit SilA |
| 17102_plasmid_0 | *Phytobacter ursingii* | Pu-PT4b | 4 | silB | S48083_KC:i:6926335 | 15355 | 16644 | - | Cu(+)/Ag(+) efflux RND transport | plus | STRESS | METAL | COPPER/SILVER | COPPER/SILVER | BLASTX | 430 | 430 | 100 | 96,05 | 430 | AAD11748.1 | Cu(+)/Ag(+) efflux RND transporter periplasmic adaptor subunit Si |
| 17102_plasmid_0 | *Phytobacter ursingii* | Pu-PT4b | 4 | silF | S48083_KC:i:6926335 | 16761 | 17111 | - | Cu(+)/Ag(+) efflux RND transport | plus | STRESS | METAL | COPPER/SILVER | COPPER/SILVER | BLASTX | 117 | 117 | 100 | 96,58 | 117 | KGL71342.1 | Cu(+)/Ag(+) efflux RND transporter periplasmic metallochaperone |
| 17102_plasmid_0 | *Phytobacter ursingii* | Pu-PT4b | 4 | silC | S48083_KC:i:6926335 | 17144 | 18526 | - | Cu(+)/Ag(+) efflux RND transport | plus | STRESS | METAL | COPPER/SILVER | COPPER/SILVER | BLASTX | 461 | 461 | 100 | 96,96 | 461 | SPD-PT96884.1 | Cu(+)/Ag(+) efflux RND transporter outer membrane channel SilC |
| 17102_plasmid_0 | *Phytobacter ursingii* | Pu-PT4b | 4 | silR | S48083_KC:i:6926335 | 18715 | 19392 | + | copper/silver response regulator | plus | STRESS | METAL | COPPER/SILVER | COPPER/SILVER | BLASTX | 226 | 226 | 100 | 97,79 | 226 | SPD-PT96883.1 | copper/silver response regulator transcription factor SilR |
| 17102_plasmid_0 | *Phytobacter ursingii* | Pu-PT4b | 4 | silS | S48083_KC:i:6926335 | 19388 | 20842 | + | copper/silver sensor histidine kina | plus | STRESS | METAL | COPPER/SILVER | COPPER/SILVER | BLASTX | 485 | 491 | 98,78 | 98,14 | 485 | SPD-PT96882.1 | copper/silver sensor histidine kinase SilS |
| 17102_plasmid_0 | *Phytobacter ursingii* | Pu-PT4b | 4 | arsR | S51042_KC:i:4254976 | 276 | 626 | + | As(III)-sensing metalloregulatory | plus | STRESS | METAL | ARSENIC | ARSENIC | EXACTX | 117 | 117 | 100 | 100 | 117 | AAB09624.1 | As(III)-sensing metalloregulatory transcriptional repressor ArsR |
| 17102_plasmid_0 | *Phytobacter ursingii* | Pu-PT4b | 4 | arsD | S51042_KC:i:4254976 | 677 | 1036 | + | arsenite efflux transporter metallo | plus | STRESS | METAL | ARSENIC | ARSENITE | BLASTX | 120 | 120 | 100 | 98,33 | 120 | AAB09625.1 | arsenite efflux transporter metallochaperone ArsD |
| 17102_plasmid_0 | *Phytobacter ursingii* | Pu-PT4b | 4 | arsA | S51042_KC:i:4254976 | 1057 | 2805 | + | arsenite efflux transporter ATPase | plus | STRESS | METAL | ARSENIC | ARSENITE | BLASTX | 583 | 583 | 100 | 99,14 | 583 | AAB09626.1 | arsenite efflux transporter ATPase subunit ArsA |
| 17102_plasmid_0 | *Phytobacter ursingii* | Pu-PT4b | 4 | arsB | S51042_KC:i:4254976 | 2857 | 4143 | + | arsenite efflux transporter membr | plus | STRESS | METAL | ARSENIC | ARSENITE | BLASTX | 429 | 429 | 100 | 98,37 | 429 | BAA24823.1 | arsenite efflux transporter membrane subunit ArsB |
| 17102_plasmid_0 | *Phytobacter ursingii* | Pu-PT4b | 4 | arsC | S51042_KC:i:4254976 | 4159 | 4581 | + | glutaredoxin-dependent arsenate | plus | STRESS | METAL | ARSENIC | ARSENATE | BLASTX | 141 | 141 | 100 | 99,29 | 141 | AAB09628.1 | glutaredoxin-dependent arsenate reductase |
| 17102_plasmid_0 | *Phytobacter ursingii* | Pu-PT4b | 4 | ant(2")-Ia | S51074_KC:i:1678992 | 5000 | 5530 | + | aminoglycoside nucleotidyltransfe | core | AMR | AMR | AMINOGLYCOSIDE | GENTAMICIN/KANA | EXACTX | 177 | 177 | 100 | 100 | 177 | WP_000381802. | aminoglycoside nucleotidyltransferase ANT(2")-Ia |
| 17102_plasmid_0 | *Phytobacter ursingii* | Pu-PT4b | 4 | aadA2 | S51074_KC:i:1678992 | 5591 | 6379 | + | ANT(3")-Ia family aminoglycoside | core | AMR | AMR | AMINOGLYCOSIDE | STREPTOMYCIN | EXACTX | 263 | 263 | 100 | 100 | 263 | WP_001261740. | ANT(3")-Ia family aminoglycoside nucleotidyltransferase AadA2 |
| 17102_plasmid_0 | *Phytobacter ursingii* | Pu-PT4b | 4 | qnrA1 | S8212_KC:i:1022988 | 1462 | 2115 | - | quinolone resistance pentapeptid | core | AMR | AMR | QUINOLONE | QUINOLONE | ALLELEX | 218 | 218 | 100 | 100 | 218 | WP_012579084. | quinolone resistance pentapeptide repeat protein QnrA1 |
| 17102_plasmid_Unbinned | *Phytobacter ursingii* | Pu-PT4b | 16 | aph(3')-Ia | S24364_KC:i:3140658 | 181 | 993 | + | aminoglycoside O-phosphotransf | core | AMR | AMR | AMINOGLYCOSIDE | KANAMYCIN | EXACTX | 271 | 271 | 100 | 100 | 271 | WP_012695470. | aminoglycoside O-phosphotransferase APH(3')-Ia |
| 17108_chromosome | *Phytobacter ursingii* | Pu-PT4b | | fieF | contig_1 | 609755 | 610627 | + | CDF family cation-efflux transpor | plus | STRESS | METAL | NA | NA | BLASTX | 291 | 300 | 97 | 87,97 | 291 | BAB89353.1 | CDF family cation-efflux transporter FieF |
| 17108_chromosome | *Phytobacter ursingii* | Pu-PT4b | | aph(3')-Ia | contig_1 | 1899783 | 1900595 | + | aminoglycoside O-phosphotransf | core | AMR | AMR | AMINOGLYCOSIDE | KANAMYCIN | EXACTX | 271 | 271 | 100 | 100 | 271 | WP_012695470. | aminoglycoside O-phosphotransferase APH(3')-Ia |
| 17108_chromosome | *Phytobacter ursingii* | Pu-PT4b | | clpK | contig_1 | 1908315 | 1911101 | - | heat shock survival AAA family AT | plus | STRESS | HEAT | NA | NA | BLASTX | 929 | 949 | 97,89 | 99,25 | 929 | ASF80763.1 | heat shock survival AAA family ATPase ClpK |
| 17108_chromosome | *Phytobacter ursingii* | Pu-PT4b | | hsp20 | contig_1 | 1911210 | 1911776 | - | small heat shock protein sHSP20 | plus | STRESS | HEAT | NA | NA | EXACTX | 189 | 189 | 100 | 100 | 189 | CDY80020.1 | small heat shock protein sHSP20 |
| 17108_chromosome | *Phytobacter ursingii* | Pu-PT4b | | arsR | contig_1 | 3077192 | 3077542 | + | As(III)-sensing metalloregulatory | plus | STRESS | METAL | ARSENIC | ARSENIC | EXACTX | 117 | 117 | 100 | 100 | 117 | AAB09624.1 | As(III)-sensing metalloregulatory transcriptional repressor ArsR |
| 17108_chromosome | *Phytobacter ursingii* | Pu-PT4b | | arsD | contig_1 | 3077593 | 3077952 | + | arsenite efflux transporter metallo | plus | STRESS | METAL | ARSENIC | ARSENITE | BLASTX | 120 | 120 | 100 | 98,33 | 120 | AAB09625.1 | arsenite efflux transporter metallochaperone ArsD |
| 17108_chromosome | *Phytobacter ursingii* | Pu-PT4b | | arsA | contig_1 | 3077973 | 3079721 | + | arsenite efflux transporter ATPase | plus | STRESS | METAL | ARSENIC | ARSENITE | BLASTX | 583 | 583 | 100 | 99,14 | 583 | AAB09626.1 | arsenite efflux transporter ATPase subunit ArsA |
| 17108_chromosome | *Phytobacter ursingii* | Pu-PT4b | | arsB | contig_1 | 3079773 | 3081059 | + | arsenite efflux transporter membr | plus | STRESS | METAL | ARSENIC | ARSENITE | BLASTX | 429 | 429 | 100 | 98,37 | 429 | BAA24823.1 | arsenite efflux transporter membrane subunit ArsB |
| 17108_chromosome | *Phytobacter ursingii* | Pu-PT4b | | arsC | contig_1 | 3081075 | 3081497 | + | glutaredoxin-dependent arsenate | plus | STRESS | METAL | ARSENIC | ARSENATE | BLASTX | 141 | 141 | 100 | 99,29 | 141 | AAB09628.1 | glutaredoxin-dependent arsenate reductase |
| 17108_chromosome | *Phytobacter ursingii* | Pu-PT4b | | aph(3')-Ia | contig_1 | 3382389 | 3383201 | - | aminoglycoside O-phosphotransf | core | AMR | AMR | AMINOGLYCOSIDE | KANAMYCIN | EXACTX | 271 | 271 | 100 | 100 | 271 | WP_012695470. | aminoglycoside O-phosphotransferase APH(3')-Ia |
| 17108_chromosome | *Phytobacter ursingii* | Pu-PT4b | | arsC | contig_1 | 3475641 | 3476063 | - | glutaredoxin-dependent arsenate | plus | STRESS | METAL | ARSENIC | ARSENATE | BLASTX | 141 | 141 | 100 | 99,29 | 141 | AAB09628.1 | glutaredoxin-dependent arsenate reductase |
| 17108_chromosome | *Phytobacter ursingii* | Pu-PT4b | | arsB | contig_1 | 3476079 | 3477365 | - | arsenite efflux transporter membr | plus | STRESS | METAL | ARSENIC | ARSENITE | BLASTX | 429 | 429 | 100 | 98,37 | 429 | BAA24823.1 | arsenite efflux transporter membrane subunit ArsB |
| 17108_chromosome | *Phytobacter ursingii* | Pu-PT4b | | arsA | contig_1 | 3477417 | 3479165 | - | arsenite efflux transporter ATPase | plus | STRESS | METAL | ARSENIC | ARSENITE | BLASTX | 583 | 583 | 100 | 99,14 | 583 | AAB09626.1 | arsenite efflux transporter ATPase subunit ArsA |
| 17108_chromosome | *Phytobacter ursingii* | Pu-PT4b | | arsD | contig_1 | 3479186 | 3479545 | - | arsenite efflux transporter metallo | plus | STRESS | METAL | ARSENIC | ARSENITE | BLASTX | 120 | 120 | 100 | 98,33 | 120 | AAB09625.1 | arsenite efflux transporter metallochaperone ArsD |
| 17108_chromosome | *Phytobacter ursingii* | Pu-PT4b | | arsR | contig_1 | 3479596 | 3479946 | - | As(III)-sensing metalloregulatory | plus | STRESS | METAL | ARSENIC | ARSENIC | EXACTX | 117 | 117 | 100 | 100 | 117 | AAB09624.1 | As(III)-sensing metalloregulatory transcriptional repressor ArsR |
| 17108_chromosome | *Phytobacter ursingii* | Pu-PT4b | | aph(3')-Ia | contig_1 | 3977248 | 3978060 | + | aminoglycoside O-phosphotransf | core | AMR | AMR | AMINOGLYCOSIDE | KANAMYCIN | EXACTX | 271 | 271 | 100 | 100 | 271 | WP_012695470. | aminoglycoside O-phosphotransferase APH(3')-Ia |
| 17108_chromosome | *Phytobacter ursingii* | Pu-PT4b | | aph(3')-Ia | contig_1 | 4499947 | 4500759 | - | aminoglycoside O-phosphotransf | core | AMR | AMR | AMINOGLYCOSIDE | KANAMYCIN | EXACTX | 271 | 271 | 100 | 100 | 271 | WP_012695470. | aminoglycoside O-phosphotransferase APH(3')-Ia |
| 17108_plasmid_1 | *Phytobacter ursingii* | Pu-PT4b | 4 | ant(2")-Ia | contig_2 | 20715 | 21245 | + | aminoglycoside nucleotidyltransfe | core | AMR | AMR | AMINOGLYCOSIDE | GENTAMICIN/KANA | EXACTX | 177 | 177 | 100 | 100 | 177 | WP_000381802. | aminoglycoside nucleotidyltransferase ANT(2")-Ia |
| 17108_plasmid_1 | *Phytobacter ursingii* | Pu-PT4b | 4 | aadA2 | contig_2 | 21306 | 22094 | + | ANT(3")-Ia family aminoglycoside | core | AMR | AMR | AMINOGLYCOSIDE | STREPTOMYCIN | EXACTX | 263 | 263 | 100 | 100 | 263 | WP_001261740. | ANT(3")-Ia family aminoglycoside nucleotidyltransferase AadA2 |
| 17108_plasmid_1 | *Phytobacter ursingii* | Pu-PT4b | 4 | qacEdelta1 | contig_2 | 22261 | 22605 | + | quaternary ammonium compound | core | STRESS | BIOCIDE | QUATERNARY AMM | QUATERNARY AMM | ALLELEX | 115 | 115 | 100 | 100 | 115 | WP_000679427. | quaternary ammonium compound efflux SMR transporter QacE de |
| 17108_plasmid_1 | *Phytobacter ursingii* | Pu-PT4b | 4 | sul1 | contig_2 | 22602 | 23438 | + | sulfonamide-resistant dihydropter | core | AMR | AMR | SULFONAMIDE | SULFONAMIDE | EXACTX | 279 | 279 | 100 | 100 | 279 | WP_000259031. | sulfonamide-resistant dihydropteroate synthase Sul1 |
| 17108_plasmid_1 | *Phytobacter ursingii* | Pu-PT4b | 4 | qnrA1 | contig_2 | 25656 | 26309 | + | quinolone resistance pentapeptid | core | AMR | AMR | QUINOLONE | QUINOLONE | ALLELEX | 218 | 218 | 100 | 100 | 218 | WP_012579084. | quinolone resistance pentapeptide repeat protein QnrA1 |

| | | | | | | | | | | | | | | | | | | | | | | |
|---|---|---|---|---|---|---|---|---|---|---|---|---|---|---|---|---|---|---|---|---|---|---|
| 17108_plasmid_1 | *Phytobacter ursingii* | Pu-PT4b | 4 | qacE | contig_2 | 27683 | 27967 | + | quaternary ammonium compound | core | STRESS | BIOCIDE | QUATERNARY AMM | QUATERNARY AMM | PARTIALX | 95 | 115 | 82,61 | 95,79 | 95 | WP_000679427. | quaternary ammonium compound efflux SMR transporter QacE de |
| 17108_plasmid_1 | *Phytobacter ursingii* | Pu-PT4b | 4 | sul1 | contig_2 | 27964 | 28800 | + | sulfonamide-resistant dihydropter | core | AMR | AMR | SULFONAMIDE | SULFONAMIDE | EXACTX | 279 | 279 | 100 | 100 | 279 | WP_000259031. | sulfonamide-resistant dihydropteroate synthase Sul1 |
| 17108_plasmid_1 | *Phytobacter ursingii* | Pu-PT4b | 4 | merR | contig_2 | 39826 | 40251 | - | mercury resistance transcriptiona | plus | STRESS | METAL | MERCURY | MERCURY | BLASTX | 142 | 144 | 98,61 | 92,96 | 142 | CAA77320.1 | mercury resistance transcriptional regulator MerR |
| 17108_plasmid_1 | *Phytobacter ursingii* | Pu-PT4b | 4 | merT | contig_2 | 40341 | 40685 | + | mercuric transport protein MerT | plus | STRESS | METAL | MERCURY | MERCURY | BLASTX | 115 | 116 | 99,14 | 99,13 | 115 | CAA70196.1 | mercuric transport protein MerT |
| 17108_plasmid_1 | *Phytobacter ursingii* | Pu-PT4b | 4 | merA | contig_2 | 41471 | 43153 | + | mercury(II) reductase | plus | STRESS | METAL | MERCURY | MERCURY | BLASTX | 561 | 561 | 100 | 93,23 | 561 | ACU65296.1 | mercury(II) reductase |
| 17108_plasmid_1 | *Phytobacter ursingii* | Pu-PT4b | 4 | merD | contig_2 | 43174 | 43536 | + | mercury resistance co-regulator M | plus | STRESS | METAL | MERCURY | MERCURY | BLASTX | 121 | 121 | 100 | 90,08 | 121 | AAC38221.1 | mercury resistance co-regulator MerD |
| 17108_plasmid_1 | *Phytobacter ursingii* | Pu-PT4b | 4 | merE | contig_2 | 43536 | 43769 | + | broad-spectrum mercury transpor | plus | STRESS | METAL | MERCURY | MERCURY | BLASTX | 78 | 78 | 100 | 96,15 | 78 | AAC38236.1 | broad-spectrum mercury transporter MerE |
| 17108_plasmid_1 | *Phytobacter ursingii* | Pu-PT4b | 4 | aph(3')-Ia | contig_2 | 89640 | 90452 | - | aminoglycoside O-phosphotransf | core | AMR | AMR | AMINOGLYCOSIDE | KANAMYCIN | EXACTX | 271 | 271 | 100 | 100 | 271 | WP_012695470. | aminoglycoside O-phosphotransferase APH(3')-Ia |
| 17108_plasmid_1 | *Phytobacter ursingii* | Pu-PT4b | 4 | pcoS | contig_2 | 95064 | 96461 | - | copper resistance membrane spa | plus | STRESS | METAL | COPPER | COPPER | BLASTX | 466 | 466 | 100 | 98,71 | 466 | CAA58530.1 | copper resistance membrane spanning protein PcoS |
| 17108_plasmid_1 | *Phytobacter ursingii* | Pu-PT4b | 4 | pcoR | contig_2 | 96461 | 97138 | - | copper response regulator transc | plus | STRESS | METAL | COPPER | COPPER | EXACTX | 226 | 226 | 100 | 100 | 226 | CAA58529.1 | copper response regulator transcription factor PcoR |
| 17108_plasmid_1 | *Phytobacter ursingii* | Pu-PT4b | 4 | pcoD | contig_2 | 97196 | 98122 | - | copper resistance inner membran | plus | STRESS | METAL | COPPER | COPPER | EXACTX | 309 | 309 | 100 | 100 | 309 | CAA58528.1 | copper resistance inner membrane protein PcoD |
| 17108_plasmid_1 | *Phytobacter ursingii* | Pu-PT4b | 4 | pcoC | contig_2 | 98130 | 98507 | - | copper resistance system metallo | plus | STRESS | METAL | COPPER | COPPER | EXACTX | 126 | 126 | 100 | 100 | 126 | CAA58527.1 | copper resistance system metallochaperone PcoC |
| 17108_plasmid_1 | *Phytobacter ursingii* | Pu-PT4b | 4 | pcoB | contig_2 | 98550 | 99437 | - | copper-binding protein PcoB | plus | STRESS | METAL | COPPER | COPPER | BLASTX | 296 | 296 | 100 | 99,66 | 296 | CAA58526.1 | copper-binding protein PcoB |
| 17108_plasmid_1 | *Phytobacter ursingii* | Pu-PT4b | 4 | pcoA | contig_2 | 99446 | 101260 | - | multicopper oxidase PcoA | plus | STRESS | METAL | COPPER | COPPER | EXACTX | 605 | 605 | 100 | 100 | 605 | CAA58525.1 | multicopper oxidase PcoA |
| 17108_plasmid_1 | *Phytobacter ursingii* | Pu-PT4b | 4 | silP | contig_2 | 103245 | 105713 | - | Ag(+)-translocating P-type ATPas | plus | STRESS | METAL | SILVER | SILVER | BLASTX | 823 | 824 | 100 | 98,54 | 824 | AAD11750.1 | Ag(+)-translocating P-type ATPase SilP |
| 17108_plasmid_1 | *Phytobacter ursingii* | Pu-PT4b | 4 | silA | contig_2 | 106341 | 109484 | - | Cu(+)/Ag(+) efflux RND transport | plus | STRESS | METAL | COPPER/SILVER | COPPER/SILVER | BLASTX | 1048 | 1048 | 100 | 99,14 | 1048 | AAD11749.1 | Cu(+)/Ag(+) efflux RND transporter permease subunit SilA |
| 17108_plasmid_1 | *Phytobacter ursingii* | Pu-PT4b | 4 | silB | contig_2 | 109498 | 110787 | - | Cu(+)/Ag(+) efflux RND transport | plus | STRESS | METAL | COPPER/SILVER | COPPER/SILVER | BLASTX | 430 | 430 | 100 | 96,05 | 430 | AAD11748.1 | Cu(+)/Ag(+) efflux RND transporter periplasmic adaptor subunit Si |
| 17108_plasmid_1 | *Phytobacter ursingii* | Pu-PT4b | 4 | silF | contig_2 | 110904 | 111254 | - | Cu(+)/Ag(+) efflux RND transport | plus | STRESS | METAL | COPPER/SILVER | COPPER/SILVER | BLASTX | 117 | 117 | 100 | 96,58 | 117 | KGL71342.1 | Cu(+)/Ag(+) efflux RND transporter periplasmic metallochaperone |
| 17108_plasmid_1 | *Phytobacter ursingii* | Pu-PT4b | 4 | silC | contig_2 | 111287 | 112669 | - | Cu(+)/Ag(+) efflux RND transport | plus | STRESS | METAL | COPPER/SILVER | COPPER/SILVER | BLASTX | 461 | 461 | 100 | 96,96 | 461 | SPD-PT96884.1 | Cu(+)/Ag(+) efflux RND transporter outer membrane channel SilC |
| 17108_plasmid_1 | *Phytobacter ursingii* | Pu-PT4b | 4 | silR | contig_2 | 112858 | 113535 | + | copper/silver response regulator | plus | STRESS | METAL | COPPER/SILVER | COPPER/SILVER | BLASTX | 226 | 226 | 100 | 97,79 | 226 | SPD-PT96883.1 | copper/silver response regulator transcription factor SilR |
| 17108_plasmid_1 | *Phytobacter ursingii* | Pu-PT4b | 4 | silS | contig_2 | 113531 | 114985 | + | copper/silver sensor histidine kina | plus | STRESS | METAL | COPPER/SILVER | COPPER/SILVER | BLASTX | 485 | 491 | 98,78 | 98,14 | 485 | SPD-PT96882.1 | copper/silver sensor histidine kinase SilS |
| 17108_plasmid_1 | *Phytobacter ursingii* | Pu-PT4b | 4 | merR | contig_2 | 157860 | 158285 | - | mercury resistance transcriptiona | plus | STRESS | METAL | MERCURY | MERCURY | BLASTX | 142 | 144 | 98,61 | 92,96 | 142 | CAA77320.1 | mercury resistance transcriptional regulator MerR |
| 17108_plasmid_1 | *Phytobacter ursingii* | Pu-PT4b | 4 | merT | contig_2 | 158375 | 158719 | + | mercuric transport protein MerT | plus | STRESS | METAL | MERCURY | MERCURY | BLASTX | 115 | 116 | 99,14 | 99,13 | 115 | CAA70196.1 | mercuric transport protein MerT |
| 17108_plasmid_1 | *Phytobacter ursingii* | Pu-PT4b | 4 | merA | contig_2 | 159505 | 161187 | + | mercury(II) reductase | plus | STRESS | METAL | MERCURY | MERCURY | BLASTX | 561 | 561 | 100 | 93,23 | 561 | ACU65296.1 | mercury(II) reductase |
| 17108_plasmid_1 | *Phytobacter ursingii* | Pu-PT4b | 4 | merD | contig_2 | 161208 | 161570 | + | mercury resistance co-regulator M | plus | STRESS | METAL | MERCURY | MERCURY | BLASTX | 121 | 121 | 100 | 90,08 | 121 | AAC38221.1 | mercury resistance co-regulator MerD |
| 17108_plasmid_1 | *Phytobacter ursingii* | Pu-PT4b | 4 | merE | contig_2 | 161570 | 161803 | + | broad-spectrum mercury transpor | plus | STRESS | METAL | MERCURY | MERCURY | BLASTX | 78 | 78 | 100 | 96,15 | 78 | AAC38236.1 | broad-spectrum mercury transporter MerE |
| 17108_plasmid_1 | *Phytobacter ursingii* | Pu-PT4b | 4 | arsR | contig_2 | 177776 | 178126 | + | As(III)-sensing metalloregulatory | plus | STRESS | METAL | ARSENIC | ARSENIC | EXACTX | 117 | 117 | 100 | 100 | 117 | AAB09624.1 | As(III)-sensing metalloregulatory transcriptional repressor ArsR |
| 17108_plasmid_1 | *Phytobacter ursingii* | Pu-PT4b | 4 | arsD | contig_2 | 178177 | 178536 | + | arsenite efflux transporter metallo | plus | STRESS | METAL | ARSENIC | ARSENITE | BLASTX | 120 | 120 | 100 | 98,33 | 120 | AAB09625.1 | arsenite efflux transporter metallochaperone ArsD |
| 17108_plasmid_1 | *Phytobacter ursingii* | Pu-PT4b | 4 | arsA | contig_2 | 178557 | 180305 | + | arsenite efflux transporter ATPase | plus | STRESS | METAL | ARSENIC | ARSENITE | BLASTX | 583 | 583 | 100 | 99,14 | 583 | AAB09626.1 | arsenite efflux transporter ATPase subunit ArsA |
| 17108_plasmid_1 | *Phytobacter ursingii* | Pu-PT4b | 4 | arsB | contig_2 | 180357 | 181643 | + | arsenite efflux transporter membr | plus | STRESS | METAL | ARSENIC | ARSENITE | BLASTX | 429 | 429 | 100 | 98,37 | 429 | BAA24823.1 | arsenite efflux transporter membrane subunit ArsB |
| 17108_plasmid_1 | *Phytobacter ursingii* | Pu-PT4b | 4 | arsC | contig_2 | 181659 | 182081 | + | glutaredoxin-dependent arsenate | plus | STRESS | METAL | ARSENIC | ARSENATE | BLASTX | 141 | 141 | 100 | 99,29 | 141 | AAB09628.1 | glutaredoxin-dependent arsenate reductase |
| 17110_chromosome | *Phytobacter ursingii* | Pu-PT4d | | fieF | contig_1 | 112822 | 113694 | - | CDF family cation-efflux transpor | plus | STRESS | METAL | NA | NA | BLASTX | 291 | 300 | 97 | 87,97 | 291 | BAB89353.1 | CDF family cation-efflux transporter FieF |
| 17110_chromosome | *Phytobacter ursingii* | Pu-PT4d | | aph(3')-Ia | contig_1 | 1853666 | 1854478 | + | aminoglycoside O-phosphotransf | core | AMR | AMR | AMINOGLYCOSIDE | KANAMYCIN | EXACTX | 271 | 271 | 100 | 100 | 271 | WP_012695470. | aminoglycoside O-phosphotransferase APH(3')-Ia |
| 17110_chromosome | *Phytobacter ursingii* | Pu-PT4d | | aph(3')-Ia | contig_1 | 2375807 | 2376619 | - | aminoglycoside O-phosphotransf | core | AMR | AMR | AMINOGLYCOSIDE | KANAMYCIN | EXACTX | 271 | 271 | 100 | 100 | 271 | WP_012695470. | aminoglycoside O-phosphotransferase APH(3')-Ia |
| 17110_chromosome | *Phytobacter ursingii* | Pu-PT4d | | arsR | contig_1 | 2873924 | 2874274 | + | As(III)-sensing metalloregulatory | plus | STRESS | METAL | ARSENIC | ARSENIC | EXACTX | 117 | 117 | 100 | 100 | 117 | AAB09624.1 | As(III)-sensing metalloregulatory transcriptional repressor ArsR |
| 17110_chromosome | *Phytobacter ursingii* | Pu-PT4d | | arsD | contig_1 | 2874325 | 2874684 | + | arsenite efflux transporter metallo | plus | STRESS | METAL | ARSENIC | ARSENITE | BLASTX | 120 | 120 | 100 | 98,33 | 120 | AAB09625.1 | arsenite efflux transporter metallochaperone ArsD |
| 17110_chromosome | *Phytobacter ursingii* | Pu-PT4d | | arsA | contig_1 | 2874705 | 2876453 | + | arsenite efflux transporter ATPase | plus | STRESS | METAL | ARSENIC | ARSENITE | BLASTX | 583 | 583 | 100 | 99,14 | 583 | AAB09626.1 | arsenite efflux transporter ATPase subunit ArsA |
| 17110_chromosome | *Phytobacter ursingii* | Pu-PT4d | | arsB | contig_1 | 2876505 | 2877791 | + | arsenite efflux transporter membr | plus | STRESS | METAL | ARSENIC | ARSENITE | BLASTX | 429 | 429 | 100 | 98,37 | 429 | BAA24823.1 | arsenite efflux transporter membrane subunit ArsB |
| 17110_chromosome | *Phytobacter ursingii* | Pu-PT4d | | arsC | contig_1 | 2877807 | 2878229 | + | glutaredoxin-dependent arsenate | plus | STRESS | METAL | ARSENIC | ARSENATE | BLASTX | 141 | 141 | 100 | 99,29 | 141 | AAB09628.1 | glutaredoxin-dependent arsenate reductase |
| 17110_chromosome | *Phytobacter ursingii* | Pu-PT4d | | aph(3')-Ia | contig_1 | 2970670 | 2971482 | + | aminoglycoside O-phosphotransf | core | AMR | AMR | AMINOGLYCOSIDE | KANAMYCIN | EXACTX | 271 | 271 | 100 | 100 | 271 | WP_012695470. | aminoglycoside O-phosphotransferase APH(3')-Ia |
| 17110_chromosome | *Phytobacter ursingii* | Pu-PT4d | | arsC | contig_1 | 3272371 | 3272793 | - | glutaredoxin-dependent arsenate | plus | STRESS | METAL | ARSENIC | ARSENATE | BLASTX | 141 | 141 | 100 | 98,58 | 141 | AAB09628.1 | glutaredoxin-dependent arsenate reductase |
| 17110_chromosome | *Phytobacter ursingii* | Pu-PT4d | | arsB | contig_1 | 3272809 | 3274095 | - | arsenite efflux transporter membr | plus | STRESS | METAL | ARSENIC | ARSENITE | BLASTX | 429 | 429 | 100 | 98,37 | 429 | BAA24823.1 | arsenite efflux transporter membrane subunit ArsB |
| 17110_chromosome | *Phytobacter ursingii* | Pu-PT4d | | arsA | contig_1 | 3274147 | 3275895 | - | arsenite efflux transporter ATPase | plus | STRESS | METAL | ARSENIC | ARSENITE | BLASTX | 583 | 583 | 100 | 99,14 | 583 | AAB09626.1 | arsenite efflux transporter ATPase subunit ArsA |
| 17110_chromosome | *Phytobacter ursingii* | Pu-PT4d | | arsD | contig_1 | 3275916 | 3276275 | - | arsenite efflux transporter metallo | plus | STRESS | METAL | ARSENIC | ARSENITE | BLASTX | 120 | 120 | 100 | 98,33 | 120 | AAB09625.1 | arsenite efflux transporter metallochaperone ArsD |
| 17110_chromosome | *Phytobacter ursingii* | Pu-PT4d | | arsR | contig_1 | 3276326 | 3276676 | - | As(III)-sensing metalloregulatory | plus | STRESS | METAL | ARSENIC | ARSENIC | EXACTX | 117 | 117 | 100 | 100 | 117 | AAB09624.1 | As(III)-sensing metalloregulatory transcriptional repressor ArsR |
| 17110_chromosome | *Phytobacter ursingii* | Pu-PT4d | | hsp20 | contig_1 | 4441518 | 4442084 | + | small heat shock protein sHSP20 | plus | STRESS | HEAT | NA | NA | EXACTX | 189 | 189 | 100 | 100 | 189 | CDY80020.1 | small heat shock protein sHSP20 |
| 17110_chromosome | *Phytobacter ursingii* | Pu-PT4d | | clpK | contig_1 | 4442193 | 4444979 | + | heat shock survival AAA family AT | plus | STRESS | HEAT | NA | NA | BLASTX | 929 | 949 | 97,89 | 99,25 | 929 | ASF80763.1 | heat shock survival AAA family ATPase ClpK |
| 17110_chromosome | *Phytobacter ursingii* | Pu-PT4d | | aph(3')-Ia | contig_1 | 4452699 | 4453511 | - | aminoglycoside O-phosphotransf | core | AMR | AMR | AMINOGLYCOSIDE | KANAMYCIN | EXACTX | 271 | 271 | 100 | 100 | 271 | WP_012695470. | aminoglycoside O-phosphotransferase APH(3')-Ia |
| 17110_plasmid_1 | *Phytobacter ursingii* | Pu-PT4d | 9 | arsC | contig_2 | 11659 | 12081 | - | glutaredoxin-dependent arsenate | plus | STRESS | METAL | ARSENIC | ARSENATE | BLASTX | 141 | 141 | 100 | 99,29 | 141 | AAB09628.1 | glutaredoxin-dependent arsenate reductase |
| 17110_plasmid_1 | *Phytobacter ursingii* | Pu-PT4d | 9 | arsB | contig_2 | 12097 | 13383 | - | arsenite efflux transporter membr | plus | STRESS | METAL | ARSENIC | ARSENITE | BLASTX | 429 | 429 | 100 | 98,37 | 429 | BAA24823.1 | arsenite efflux transporter membrane subunit ArsB |
| 17110_plasmid_1 | *Phytobacter ursingii* | Pu-PT4d | 9 | arsA | contig_2 | 13435 | 15183 | - | arsenite efflux transporter ATPase | plus | STRESS | METAL | ARSENIC | ARSENITE | BLASTX | 583 | 583 | 100 | 99,14 | 583 | AAB09626.1 | arsenite efflux transporter ATPase subunit ArsA |
| 17110_plasmid_1 | *Phytobacter ursingii* | Pu-PT4d | 9 | arsD | contig_2 | 15204 | 15563 | - | arsenite efflux transporter metallo | plus | STRESS | METAL | ARSENIC | ARSENITE | BLASTX | 120 | 120 | 100 | 98,33 | 120 | AAB09625.1 | arsenite efflux transporter metallochaperone ArsD |
| 17110_plasmid_1 | *Phytobacter ursingii* | Pu-PT4d | 9 | arsR | contig_2 | 15614 | 15964 | - | As(III)-sensing metalloregulatory | plus | STRESS | METAL | ARSENIC | ARSENIC | EXACTX | 117 | 117 | 100 | 100 | 117 | AAB09624.1 | As(III)-sensing metalloregulatory transcriptional repressor ArsR |
| 17110_plasmid_1 | *Phytobacter ursingii* | Pu-PT4d | 9 | merE | contig_2 | 31937 | 32170 | - | broad-spectrum mercury transpor | plus | STRESS | METAL | MERCURY | MERCURY | BLASTX | 78 | 78 | 100 | 96,15 | 78 | AAC38236.1 | broad-spectrum mercury transporter MerE |
| 17110_plasmid_1 | *Phytobacter ursingii* | Pu-PT4d | 9 | merD | contig_2 | 32170 | 32532 | - | mercury resistance co-regulator M | plus | STRESS | METAL | MERCURY | MERCURY | BLASTX | 121 | 121 | 100 | 90,08 | 121 | AAC38221.1 | mercury resistance co-regulator MerD |
| 17110_plasmid_1 | *Phytobacter ursingii* | Pu-PT4d | 9 | merA | contig_2 | 32553 | 34235 | - | mercury(II) reductase | plus | STRESS | METAL | MERCURY | MERCURY | BLASTX | 561 | 561 | 100 | 93,23 | 561 | ACU65296.1 | mercury(II) reductase |
| 17110_plasmid_1 | *Phytobacter ursingii* | Pu-PT4d | 9 | merT | contig_2 | 35021 | 35365 | - | mercuric transport protein MerT | plus | STRESS | METAL | MERCURY | MERCURY | BLASTX | 115 | 116 | 99,14 | 99,13 | 115 | CAA70196.1 | mercuric transport protein MerT |
| 17110_plasmid_1 | *Phytobacter ursingii* | Pu-PT4d | 9 | merR | contig_2 | 35455 | 35880 | + | mercury resistance transcriptiona | plus | STRESS | METAL | MERCURY | MERCURY | BLASTX | 142 | 144 | 98,61 | 92,96 | 142 | CAA77320.1 | mercury resistance transcriptional regulator MerR |
| 17110_plasmid_1 | *Phytobacter ursingii* | Pu-PT4d | 9 | silS | contig_2 | 78755 | 80209 | - | copper/silver sensor histidine kina | plus | STRESS | METAL | COPPER/SILVER | COPPER/SILVER | BLASTX | 485 | 491 | 98,78 | 98,14 | 485 | SPD-PT96882.1 | copper/silver sensor histidine kinase SilS |
| 17110_plasmid_1 | *Phytobacter ursingii* | Pu-PT4d | 9 | silR | contig_2 | 80205 | 80882 | - | copper/silver response regulator | plus | STRESS | METAL | COPPER/SILVER | COPPER/SILVER | BLASTX | 226 | 226 | 100 | 97,79 | 226 | SPD-PT96883.1 | copper/silver response regulator transcription factor SilR |
| 17110_plasmid_1 | *Phytobacter ursingii* | Pu-PT4d | 9 | silC | contig_2 | 81071 | 82453 | + | Cu(+)/Ag(+) efflux RND transport | plus | STRESS | METAL | COPPER/SILVER | COPPER/SILVER | BLASTX | 461 | 461 | 100 | 96,96 | 461 | SPD-PT96884.1 | Cu(+)/Ag(+) efflux RND transporter outer membrane channel SilC |
| 17110_plasmid_1 | *Phytobacter ursingii* | Pu-PT4d | 9 | silF | contig_2 | 82486 | 82836 | + | Cu(+)/Ag(+) efflux RND transport | plus | STRESS | METAL | COPPER/SILVER | COPPER/SILVER | BLASTX | 117 | 117 | 100 | 96,58 | 117 | KGL71342.1 | Cu(+)/Ag(+) efflux RND transporter periplasmic metallochaperone |
| 17110_plasmid_1 | *Phytobacter ursingii* | Pu-PT4d | 9 | silB | contig_2 | 82953 | 84242 | + | Cu(+)/Ag(+) efflux RND transport | plus | STRESS | METAL | COPPER/SILVER | COPPER/SILVER | BLASTX | 430 | 430 | 100 | 96,05 | 430 | AAD11748.1 | Cu(+)/Ag(+) efflux RND transporter periplasmic adaptor subunit Si |
| 17110_plasmid_1 | *Phytobacter ursingii* | Pu-PT4d | 9 | silA | contig_2 | 84256 | 87399 | + | Cu(+)/Ag(+) efflux RND transport | plus | STRESS | METAL | COPPER/SILVER | COPPER/SILVER | BLASTX | 1048 | 1048 | 100 | 99,14 | 1048 | AAD11749.1 | Cu(+)/Ag(+) efflux RND transporter permease subunit SilA |
| 17110_plasmid_1 | *Phytobacter ursingii* | Pu-PT4d | 9 | silP | contig_2 | 89156 | 90496 | + | Ag(+)-translocating P-type ATPas | plus | STRESS | METAL | SILVER | SILVER | PARTIALX | 447 | 824 | 54,25 | 99,55 | 447 | AAD11750.1 | Ag(+)-translocating P-type ATPase SilP |
| 17110_plasmid_1 | *Phytobacter ursingii* | Pu-PT4d | 9 | pcoA | contig_2 | 92481 | 94295 | + | multicopper oxidase PcoA | plus | STRESS | METAL | COPPER | COPPER | EXACTX | 605 | 605 | 100 | 100 | 605 | CAA58525.1 | multicopper oxidase PcoA |
| 17110_plasmid_1 | *Phytobacter ursingii* | Pu-PT4d | 9 | pcoB | contig_2 | 94304 | 95191 | + | copper-binding protein PcoB | plus | STRESS | METAL | COPPER | COPPER | BLASTX | 296 | 296 | 100 | 99,66 | 296 | CAA58526.1 | copper-binding protein PcoB |
| 17110_plasmid_1 | *Phytobacter ursingii* | Pu-PT4d | 9 | pcoC | contig_2 | 95234 | 95611 | + | copper resistance system metallo | plus | STRESS | METAL | COPPER | COPPER | EXACTX | 126 | 126 | 100 | 100 | 126 | CAA58527.1 | copper resistance system metallochaperone PcoC |
| 17110_plasmid_1 | *Phytobacter ursingii* | Pu-PT4d | 9 | pcoD | contig_2 | 95619 | 96545 | + | copper resistance inner membran | plus | STRESS | METAL | COPPER | COPPER | EXACTX | 309 | 309 | 100 | 100 | 309 | CAA58528.1 | copper resistance inner membrane protein PcoD |
| 17110_plasmid_1 | *Phytobacter ursingii* | Pu-PT4d | 9 | pcoR | contig_2 | 96603 | 97280 | + | copper response regulator transc | plus | STRESS | METAL | COPPER | COPPER | EXACTX | 226 | 226 | 100 | 100 | 226 | CAA58529.1 | copper response regulator transcription factor PcoR |
| 17110_plasmid_1 | *Phytobacter ursingii* | Pu-PT4d | 9 | pcoS | contig_2 | 97280 | 98677 | + | copper resistance membrane spa | plus | STRESS | METAL | COPPER | COPPER | BLASTX | 466 | 466 | 100 | 98,71 | 466 | CAA58530.1 | copper resistance membrane spanning protein PcoS |
| 17110_plasmid_1 | *Phytobacter ursingii* | Pu-PT4d | 9 | aph(3')-Ia | contig_2 | 103289 | 104101 | + | aminoglycoside O-phosphotransf | core | AMR | AMR | AMINOGLYCOSIDE | KANAMYCIN | EXACTX | 271 | 271 | 100 | 100 | 271 | WP_012695470. | aminoglycoside O-phosphotransferase APH(3')-Ia |
| 17110_plasmid_1 | *Phytobacter ursingii* | Pu-PT4d | 9 | merE | contig_2 | 149972 | 150205 | - | broad-spectrum mercury transpor | plus | STRESS | METAL | MERCURY | MERCURY | BLASTX | 78 | 78 | 100 | 96,15 | 78 | AAC38236.1 | broad-spectrum mercury transporter MerE |
| 17110_plasmid_1 | *Phytobacter ursingii* | Pu-PT4d | 9 | merD | contig_2 | 150205 | 150567 | - | mercury resistance co-regulator M | plus | STRESS | METAL | MERCURY | MERCURY | BLASTX | 121 | 121 | 100 | 90,08 | 121 | AAC38221.1 | mercury resistance co-regulator MerD |
| 17110_plasmid_1 | *Phytobacter ursingii* | Pu-PT4d | 9 | merA | contig_2 | 150588 | 152270 | - | mercury(II) reductase | plus | STRESS | METAL | MERCURY | MERCURY | BLASTX | 561 | 561 | 100 | 93,23 | 561 | ACU65296.1 | mercury(II) reductase |
| 17110_plasmid_1 | *Phytobacter ursingii* | Pu-PT4d | 9 | merT | contig_2 | 153056 | 153400 | - | mercuric transport protein MerT | plus | STRESS | METAL | MERCURY | MERCURY | BLASTX | 115 | 116 | 99,14 | 99,13 | 115 | CAA70196.1 | mercuric transport protein MerT |
| 17110_plasmid_1 | *Phytobacter ursingii* | Pu-PT4d | 9 | merR | contig_2 | 153490 | 153915 | + | mercury resistance transcriptiona | plus | STRESS | METAL | MERCURY | MERCURY | BLASTX | 142 | 144 | 98,61 | 92,96 | 142 | CAA77320.1 | mercury resistance transcriptional regulator MerR |
| 17110_plasmid_1 | *Phytobacter ursingii* | Pu-PT4d | 9 | sul1 | contig_2 | 164942 | 165778 | - | sulfonamide-resistant dihydropter | core | AMR | AMR | SULFONAMIDE | SULFONAMIDE | EXACTX | 279 | 279 | 100 | 100 | 279 | WP_000259031. | sulfonamide-resistant dihydropteroate synthase Sul1 |
| 17110_plasmid_1 | *Phytobacter ursingii* | Pu-PT4d | 9 | qacE | contig_2 | 165775 | 166059 | - | quaternary ammonium compound | core | STRESS | BIOCIDE | QUATERNARY AMM | QUATERNARY AMM | PARTIALX | 95 | 115 | 82,61 | 95,79 | 95 | WP_000679427. | quaternary ammonium compound efflux SMR transporter QacE de |
| 17110_plasmid_1 | *Phytobacter ursingii* | Pu-PT4d | 9 | qnrA1 | contig_2 | 167433 | 168086 | - | quinolone resistance pentapeptid | core | AMR | AMR | QUINOLONE | QUINOLONE | ALLELEX | 218 | 218 | 100 | 100 | 218 | WP_012579084. | quinolone resistance pentapeptide repeat protein QnrA1 |
| 17110_plasmid_1 | *Phytobacter ursingii* | Pu-PT4d | 9 | sul1 | contig_2 | 170304 | 171140 | - | sulfonamide-resistant dihydropter | core | AMR | AMR | SULFONAMIDE | SULFONAMIDE | EXACTX | 279 | 279 | 100 | 100 | 279 | WP_000259031. | sulfonamide-resistant dihydropteroate synthase Sul1 |
| 17110_plasmid_1 | *Phytobacter ursingii* | Pu-PT4d | 9 | qacEdelta1 | contig_2 | 171137 | 171481 | - | quaternary ammonium compound | core | STRESS | BIOCIDE | QUATERNARY AMM | QUATERNARY AMM | ALLELEX | 115 | 115 | 100 | 100 | 115 | WP_000679427. | quaternary ammonium compound efflux SMR transporter QacE de |
| 17110_plasmid_1 | *Phytobacter ursingii* | Pu-PT4d | 9 | aadA2 | contig_2 | 171648 | 172436 | - | ANT(3'')-Ia family aminoglycoside | core | AMR | AMR | AMINOGLYCOSIDE | STREPTOMYCIN | EXACTX | 263 | 263 | 100 | 100 | 263 | WP_001261740. | ANT(3'')-Ia family aminoglycoside nucleotidyltransferase AadA2 |
| 17110_plasmid_1 | *Phytobacter ursingii* | Pu-PT4d | 9 | ant(2'')-Ia | contig_2 | 172497 | 173027 | - | aminoglycoside nucleotidyltransfe | core | AMR | AMR | AMINOGLYCOSIDE | GENTAMICIN/KANA | EXACTX | 177 | 177 | 100 | 100 | 177 | WP_000381802. | aminoglycoside nucleotidyltransferase ANT(2'')-Ia |
| 17232_chromosome | *Phytobacter diazotrophicus* | PD-PT1 | | fieF | S12306_KC:i:15443721 | 63674 | 64549 | - | CDF family cation-efflux transpor | plus | STRESS | METAL | NA | NA | BLASTX | 292 | 300 | 97,33 | 88,36 | 292 | BAE77395.1 | CDF family cation-efflux transporter FieF |
| 17232_chromosome | *Phytobacter diazotrophicus* | PD-PT1 | | oqxB | S12882_KC:i:1288293 | 3691 | 6840 | - | multidrug efflux RND transporter | core | AMR | AMR | PHENICOL/QUINOLO | PHENICOL/QUINOL | BLASTX | 1050 | 1050 | 100 | 97,05 | 1050 | WP_004174783. | multidrug efflux RND transporter permease subunit OqxB5 |
| 17232_chromosome | *Phytobacter diazotrophicus* | PD-PT1 | | oqxA | S12882_KC:i:1288293 | 6867 | 8039 | - | multidrug efflux RND transporter | core | AMR | AMR | PHENICOL/QUINOLO | PHENICOL/QUINOL | BLASTX | 391 | 391 | 100 | 90,54 | 391 | WP_002914189. | multidrug efflux RND transporter periplasmic adaptor subunit Oqx |
| 17232_chromosome | *Phytobacter diazotrophicus* | PD-PT1 | | pcoS | S5263_KC:i:2595753 | 993 | 2390 | - | copper resistance membrane spa | plus | STRESS | METAL | COPPER | COPPER | BLASTX | 466 | 466 | 100 | 98,71 | 466 | CAA58530.1 | copper resistance membrane spanning protein PcoS |
| 17232_chromosome | *Phytobacter diazotrophicus* | PD-PT1 | | pcoR | S5263_KC:i:2595753 | 2390 | 3067 | - | copper response regulator transc | plus | STRESS | METAL | COPPER | COPPER | BLASTX | 226 | 226 | 100 | 99,56 | 226 | CAA58529.1 | copper response regulator transcription factor PcoR |
| 17232_chromosome | *Phytobacter diazotrophicus* | PD-PT1 | | pcoD | S5263_KC:i:2595753 | 3125 | 4051 | - | copper resistance inner membran | plus | STRESS | METAL | COPPER | COPPER | BLASTX | 309 | 309 | 100 | 99,68 | 309 | CAA58528.1 | copper resistance inner membrane protein PcoD |
| 17232_chromosome | *Phytobacter diazotrophicus* | PD-PT1 | | pcoC | S5263_KC:i:2595753 | 4059 | 4436 | - | copper resistance system metallo | plus | STRESS | METAL | COPPER | COPPER | EXACTX | 126 | 126 | 100 | 100 | 126 | CAA58527.1 | copper resistance system metallochaperone PcoC |

| | | | | | | | | | | | | | | | | | | | | | | |
|---|---|---|---|---|---|---|---|---|---|---|---|---|---|---|---|---|---|---|---|---|---|---|
| 17232_chromosome | *Phytobacter diazotrophicus* | PD-PT1 | | pcoB | S5263_KC:i:2595753 | 4479 | 5366 | - | copper-binding protein PcoB | plus | STRESS | METAL | COPPER | COPPER | EXACTX | 296 | 296 | 100 | 100 | 296 | CAA58526.1 | copper-binding protein PcoB |
| 17232_chromosome | *Phytobacter diazotrophicus* | PD-PT1 | | pcoA | S5263_KC:i:2595753 | 5375 | 7189 | - | multicopper oxidase PcoA | plus | STRESS | METAL | COPPER | COPPER | EXACTX | 605 | 605 | 100 | 100 | 605 | CAA58525.1 | multicopper oxidase PcoA |
| 17232_chromosome | *Phytobacter diazotrophicus* | PD-PT1 | | silP | S5263_KC:i:2595753 | 9174 | 11642 | - | Ag(+)-translocating P-type ATPas | plus | STRESS | METAL | SILVER | SILVER | BLASTX | 823 | 824 | 100 | 98,3 | 824 | AAD11750.1 | Ag(+)-translocating P-type ATPase SilP |
| 17232_chromosome | *Phytobacter diazotrophicus* | PD-PT1 | | silA | S5263_KC:i:2595753 | 12270 | 15413 | - | Cu(+)/Ag(+) efflux RND transport | plus | STRESS | METAL | COPPER/SILVER | COPPER/SILVER | BLASTX | 1048 | 1048 | 100 | 99,33 | 1048 | AAD11749.1 | Cu(+)/Ag(+) efflux RND transporter permease subunit SilA |
| 17232_chromosome | *Phytobacter diazotrophicus* | PD-PT1 | | silB | S5263_KC:i:2595753 | 15427 | 16716 | - | Cu(+)/Ag(+) efflux RND transport | plus | STRESS | METAL | COPPER/SILVER | COPPER/SILVER | BLASTX | 430 | 430 | 100 | 96,28 | 430 | AAD11748.1 | Cu(+)/Ag(+) efflux RND transporter periplasmic adaptor subunit Si |
| 17232_chromosome | *Phytobacter diazotrophicus* | PD-PT1 | | silF | S5263_KC:i:2595753 | 16833 | 17183 | - | Cu(+)/Ag(+) efflux RND transport | plus | STRESS | METAL | COPPER/SILVER | COPPER/SILVER | BLASTX | 117 | 117 | 100 | 96,58 | 117 | KGL71342.1 | Cu(+)/Ag(+) efflux RND transporter periplasmic metallochaperone |
| 17232_chromosome | *Phytobacter diazotrophicus* | PD-PT1 | | silC | S5263_KC:i:2595753 | 17216 | 18598 | - | Cu(+)/Ag(+) efflux RND transport | plus | STRESS | METAL | COPPER/SILVER | COPPER/SILVER | BLASTX | 461 | 461 | 100 | 96,96 | 461 | SPD-PT96884.1 | Cu(+)/Ag(+) efflux RND transporter outer membrane channel SilC |
| 17232_chromosome | *Phytobacter diazotrophicus* | PD-PT1 | | silR | S5263_KC:i:2595753 | 18788 | 19465 | + | copper/silver response regulator | plus | STRESS | METAL | COPPER/SILVER | COPPER/SILVER | BLASTX | 226 | 226 | 100 | 97,79 | 226 | SPD-PT96883.1 | copper/silver response regulator transcription factor SilR |
| 17232_chromosome | *Phytobacter diazotrophicus* | PD-PT1 | | silS | S5263_KC:i:2595753 | 19461 | 20930 | + | copper/silver sensor histidine kina | plus | STRESS | METAL | COPPER/SILVER | COPPER/SILVER | BLASTX | 490 | 491 | 99,8 | 98,78 | 490 | SPD-PT96882.1 | copper/silver sensor histidine kinase SilS |
| 17232_chromosome | *Phytobacter diazotrophicus* | PD-PT1 | | arsC | S8567_KC:i:7190627 | 41372 | 41794 | + | glutaredoxin-dependent arsenate | plus | STRESS | METAL | ARSENIC | ARSENATE | BLASTX | 141 | 141 | 100 | 92,2 | 141 | BAA24824.1 | glutaredoxin-dependent arsenate reductase |
| 17232_plasmid_0 | *Phytobacter diazotrophicus* | PD-PT1 | 1 | ere(A) | S10684_KC:i:892465 | 334 | 1371 | - | EreA family erythromycin esteras | core | AMR | AMR | MACROLIDE | ERYTHROMYCIN | PARTIALX | 346 | 408 | 84,8 | 100 | 346 | WP_021566672. | EreA family erythromycin esterase |
| 17232_plasmid_0 | *Phytobacter diazotrophicus* | PD-PT1 | 1 | arr | S10684_KC:i:892465 | 2255 | 2665 | - | NAD(+)--rifampin ADP-ribosyltran | core | AMR | AMR | RIFAMYCIN | RIFAMYCIN | EXACTX | 137 | 137 | 100 | 100 | 137 | WP_012695486. | NAD(+)--rifampin ADP-ribosyltransferase |
| 17232_plasmid_0 | *Phytobacter diazotrophicus* | PD-PT1 | 1 | aac(3)-IIg | S10684_KC:i:892465 | 2796 | 3602 | - | aminoglycoside N-acetyltransfera | core | AMR | AMR | AMINOGLYCOSIDE | GENTAMICIN | EXACTX | 269 | 269 | 100 | 100 | 269 | WP_012695485. | aminoglycoside N-acetyltransferase AAC(3)-IIg |
| 17232_plasmid_0 | *Phytobacter diazotrophicus* | PD-PT1 | 1 | aac(6')-IIc | S10684_KC:i:892465 | 5690 | 6268 | - | aminoglycoside N-acetyltransfera | core | AMR | AMR | AMINOGLYCOSIDE | GENTAMICIN/KANA | EXACTX | 193 | 193 | 100 | 100 | 193 | WP_012695484. | aminoglycoside N-acetyltransferase AAC(6')-IIc |
| 17232_plasmid_0 | *Phytobacter diazotrophicus* | PD-PT1 | 1 | blaSHV-12 | S11102_KC:i:502936 | 150 | 1007 | + | extended-spectrum class A beta-l | core | AMR | AMR | BETA-LACTAM | CEFIDEROCOL/CEF | ALLELEX | 286 | 286 | 100 | 100 | 286 | WP_002904004. | extended-spectrum class A beta-lactamase SHV-12 |
| 17232_plasmid_0 | *Phytobacter diazotrophicus* | PD-PT1 | 1 | qnrB4 | S343760_KC:i:1802622 | 8774 | 9415 | - | quinolone resistance pentapeptid | core | AMR | AMR | QUINOLONE | QUINOLONE | ALLELEX | 214 | 214 | 100 | 100 | 214 | WP_017900990. | quinolone resistance pentapeptide repeat protein QnrB4 |
| 17232_plasmid_0 | *Phytobacter diazotrophicus* | PD-PT1 | 1 | blaDHA-7 | S343760_KC:i:1802622 | 13542 | 14678 | - | extended-spectrum class C beta- | core | AMR | AMR | BETA-LACTAM | CEPHALOSPORIN | ALLELEX | 379 | 379 | 100 | 100 | 379 | WP_058648119. | extended-spectrum class C beta-lactamase DHA-7 |
| 17232_plasmid_0 | *Phytobacter diazotrophicus* | PD-PT1 | 1 | blaTEM-1 | S9341_KC:i:2972673 | 7947 | 8804 | + | broad-spectrum class A beta-lacta | core | AMR | AMR | BETA-LACTAM | BETA-LACTAM | ALLELEX | 286 | 286 | 100 | 100 | 286 | WP_000027057. | broad-spectrum class A beta-lactamase TEM-1 |
| 17232_plasmid_0 | *Phytobacter diazotrophicus* | PD-PT1 | 1 | merR | S9341_KC:i:2972673 | 15403 | 15828 | - | mercury resistance transcriptiona | plus | STRESS | METAL | MERCURY | MERCURY | BLASTX | 142 | 144 | 98,61 | 92,96 | 142 | CAA77320.1 | mercury resistance transcriptional regulator MerR |
| 17232_plasmid_0 | *Phytobacter diazotrophicus* | PD-PT1 | 1 | merT | S9341_KC:i:2972673 | 15918 | 16262 | + | mercuric transport protein MerT | plus | STRESS | METAL | MERCURY | MERCURY | BLASTX | 115 | 116 | 99,14 | 99,13 | 115 | CAA70196.1 | mercuric transport protein MerT |
| 17232_plasmid_0 | *Phytobacter diazotrophicus* | PD-PT1 | 1 | merA | S9341_KC:i:2972673 | 17048 | 18730 | + | mercury(II) reductase | plus | STRESS | METAL | MERCURY | MERCURY | BLASTX | 561 | 561 | 100 | 93,05 | 561 | ACU65296.1 | mercury(II) reductase |
| 17232_plasmid_0 | *Phytobacter diazotrophicus* | PD-PT1 | 1 | merD | S9341_KC:i:2972673 | 18751 | 19113 | + | mercury resistance co-regulator M | plus | STRESS | METAL | MERCURY | MERCURY | BLASTX | 121 | 121 | 100 | 90,08 | 121 | AAC38221.1 | mercury resistance co-regulator MerD |
| 17232_plasmid_0 | *Phytobacter diazotrophicus* | PD-PT1 | 1 | merE | S9341_KC:i:2972673 | 19113 | 19346 | + | broad-spectrum mercury transpo | plus | STRESS | METAL | MERCURY | MERCURY | BLASTX | 78 | 78 | 100 | 96,15 | 78 | AAC38236.1 | broad-spectrum mercury transporter MerE |
| 17232_plasmid_0 | *Phytobacter diazotrophicus* | PD-PT1 | 1 | sul1 | S9959_KC:i:238411 | 28 | 864 | - | sulfonamide-resistant dihydropte | core | AMR | AMR | SULFONAMIDE | SULFONAMIDE | EXACTX | 279 | 279 | 100 | 100 | 279 | WP_000259031. | sulfonamide-resistant dihydropteroate synthase Sul1 |
| 17232_plasmid_0 | *Phytobacter diazotrophicus* | PD-PT1 | 1 | qacE | S9959_KC:i:238411 | 861 | 1133 | - | quaternary ammonium compound | core | STRESS | BIOCIDE | QUATERNARY AMM | QUATERNARY AMM | PARTIAL_CO | 91 | 115 | 79,13 | 100 | 91 | WP_000679427. | quaternary ammonium compound efflux SMR transporter QacE de |
| 17444_chromosome | *Phytobacter ursingii* | Pu-PT2 | | arsC | S22545_KC:i:6296656 | 634 | 1056 | + | glutaredoxin-dependent arsenate | plus | STRESS | METAL | ARSENIC | ARSENATE | BLASTX | 141 | 141 | 100 | 95,04 | 141 | BAA24824.1 | glutaredoxin-dependent arsenate reductase |
| 17444_chromosome | *Phytobacter ursingii* | Pu-PT2 | | oqxB | S22545_KC:i:6296656 | 28403 | 31552 | - | multidrug efflux RND transporter | core | AMR | AMR | PHENICOL/QUINOLO | PHENICOL/QUINOL | BLASTX | 1050 | 1050 | 100 | 97,24 | 1050 | WP_004174783. | multidrug efflux RND transporter permease subunit OqxB5 |
| 17444_chromosome | *Phytobacter ursingii* | Pu-PT2 | | oqxA | S22545_KC:i:6296656 | 31579 | 32751 | - | multidrug efflux RND transporter | core | AMR | AMR | PHENICOL/QUINOLO | PHENICOL/QUINOL | BLASTX | 391 | 391 | 100 | 90,79 | 391 | WP_002914189. | multidrug efflux RND transporter periplasmic adaptor subunit Oqx |
| 17444_chromosome | *Phytobacter ursingii* | Pu-PT2 | | fieF | S25021_KC:i:21296582 | 74282 | 75154 | + | CDF family cation-efflux transpor | plus | STRESS | METAL | NA | NA | BLASTX | 291 | 300 | 97 | 87,97 | 291 | BAB89353.1 | CDF family cation-efflux transporter FieF |
| 17444_chromosome | *Phytobacter ursingii* | Pu-PT2 | | arsR | S2598_KC:i:413995 | 325 | 672 | + | As(III)-sensing metalloregulatory | plus | STRESS | METAL | ARSENIC | ARSENIC | BLASTX | 116 | 116 | 100 | 88,79 | 116 | AET17094.1 | As(III)-sensing metalloregulatory transcriptional repressor ArsR |
| 17444_chromosome | *Phytobacter ursingii* | Pu-PT2 | | arsD | S2598_KC:i:413995 | 723 | 1082 | + | arsenite efflux transporter metallc | plus | STRESS | METAL | ARSENIC | ARSENITE | BLASTX | 120 | 120 | 100 | 91,67 | 120 | AAB09625.1 | arsenite efflux transporter metallochaperone ArsD |
| 17444_chromosome | *Phytobacter ursingii* | Pu-PT2 | | arsA | S2598_KC:i:413995 | 1103 | 2848 | + | arsenite efflux transporter ATPase | plus | STRESS | METAL | ARSENIC | ARSENITE | BLASTX | 582 | 583 | 99,83 | 93,99 | 582 | BAA24822.1 | arsenite efflux transporter ATPase subunit ArsA |
| 17444_plasmid_0 | *Phytobacter ursingii* | Pu-PT2 | 4 | merR | S18112_KC:i:4606370 | 5098 | 5529 | - | mercury resistance transcriptiona | plus | STRESS | METAL | MERCURY | MERCURY | BLASTX | 144 | 144 | 100 | 94,44 | 144 | AAC38229.1 | mercury resistance transcriptional regulator MerR |
| 17444_plasmid_0 | *Phytobacter ursingii* | Pu-PT2 | 4 | merT | S18112_KC:i:4606370 | 5601 | 5948 | + | mercuric transport protein MerT | plus | STRESS | METAL | MERCURY | MERCURY | BLASTX | 116 | 116 | 100 | 93,97 | 116 | AAA98222.1 | mercuric transport protein MerT |
| 17444_plasmid_0 | *Phytobacter ursingii* | Pu-PT2 | 4 | merP | S18112_KC:i:4606370 | 5967 | 6236 | + | mercury resistance system peripl | plus | STRESS | METAL | MERCURY | MERCURY | BLASTX | 90 | 91 | 98,9 | 93,33 | 90 | AAA98223.1 | mercury resistance system periplasmic binding protein MerP |
| 17444_plasmid_0 | *Phytobacter ursingii* | Pu-PT2 | 4 | merF | S18112_KC:i:4606370 | 6245 | 6487 | + | mercury resistance system transp | plus | STRESS | METAL | MERCURY | MERCURY | EXACTX | 81 | 81 | 100 | 100 | 81 | ABA25986.1 | mercury resistance system transport protein MerF |
| 17444_plasmid_0 | *Phytobacter ursingii* | Pu-PT2 | 4 | merD | S18112_KC:i:4606370 | 8150 | 8512 | + | mercury resistance co-regulator M | plus | STRESS | METAL | MERCURY | MERCURY | BLASTX | 121 | 121 | 100 | 98,35 | 121 | AAC38221.1 | mercury resistance co-regulator MerD |
| 17444_plasmid_0 | *Phytobacter ursingii* | Pu-PT2 | 4 | merE | S18112_KC:i:4606370 | 8512 | 8745 | + | broad-spectrum mercury transpo | plus | STRESS | METAL | MERCURY | MERCURY | EXACTX | 78 | 78 | 100 | 100 | 78 | AAC38236.1 | broad-spectrum mercury transporter MerE |
| 17444_plasmid_0 | *Phytobacter ursingii* | Pu-PT2 | 4 | arsC | S18112_KC:i:4606370 | 18061 | 18483 | - | glutaredoxin-dependent arsenate | plus | STRESS | METAL | ARSENIC | ARSENATE | BLASTX | 141 | 141 | 100 | 99,29 | 141 | AAB09628.1 | glutaredoxin-dependent arsenate reductase |
| 17444_plasmid_0 | *Phytobacter ursingii* | Pu-PT2 | 4 | pcoS | S25105_KC:i:10584049 | 2514 | 3911 | - | copper resistance membrane spa | plus | STRESS | METAL | COPPER | COPPER | BLASTX | 466 | 466 | 100 | 98,71 | 466 | CAA58530.1 | copper resistance membrane spanning protein PcoS |
| 17444_plasmid_0 | *Phytobacter ursingii* | Pu-PT2 | 4 | pcoR | S25105_KC:i:10584049 | 3911 | 4588 | - | copper response regulator transc | plus | STRESS | METAL | COPPER | COPPER | EXACTX | 226 | 226 | 100 | 100 | 226 | CAA58529.1 | copper response regulator transcription factor PcoR |
| 17444_plasmid_0 | *Phytobacter ursingii* | Pu-PT2 | 4 | pcoD | S25105_KC:i:10584049 | 4646 | 5572 | - | copper resistance inner membran | plus | STRESS | METAL | COPPER | COPPER | EXACTX | 309 | 309 | 100 | 100 | 309 | CAA58528.1 | copper resistance inner membrane protein PcoD |
| 17444_plasmid_0 | *Phytobacter ursingii* | Pu-PT2 | 4 | pcoC | S25105_KC:i:10584049 | 5580 | 5957 | - | copper resistance system metallc | plus | STRESS | METAL | COPPER | COPPER | EXACTX | 126 | 126 | 100 | 100 | 126 | CAA58527.1 | copper resistance system metallochaperone PcoC |
| 17444_plasmid_0 | *Phytobacter ursingii* | Pu-PT2 | 4 | pcoB | S25105_KC:i:10584049 | 6000 | 6887 | - | copper-binding protein PcoB | plus | STRESS | METAL | COPPER | COPPER | BLASTX | 296 | 296 | 100 | 99,66 | 296 | CAA58526.1 | copper-binding protein PcoB |
| 17444_plasmid_0 | *Phytobacter ursingii* | Pu-PT2 | 4 | pcoA | S25105_KC:i:10584049 | 6896 | 8710 | - | multicopper oxidase PcoA | plus | STRESS | METAL | COPPER | COPPER | EXACTX | 605 | 605 | 100 | 100 | 605 | CAA58525.1 | multicopper oxidase PcoA |
| 17444_plasmid_0 | *Phytobacter ursingii* | Pu-PT2 | 4 | silP | S25105_KC:i:10584049 | 10695 | 13163 | - | Ag(+)-translocating P-type ATPas | plus | STRESS | METAL | SILVER | SILVER | BLASTX | 823 | 824 | 100 | 97,21 | 824 | AAD11750.1 | Ag(+)-translocating P-type ATPase SilP |
| 17444_plasmid_0 | *Phytobacter ursingii* | Pu-PT2 | 4 | silA | S25105_KC:i:10584049 | 13791 | 16934 | - | Cu(+)/Ag(+) efflux RND transport | plus | STRESS | METAL | COPPER/SILVER | COPPER/SILVER | BLASTX | 1048 | 1048 | 100 | 99,14 | 1048 | AAD11749.1 | Cu(+)/Ag(+) efflux RND transporter permease subunit SilA |
| 17444_plasmid_0 | *Phytobacter ursingii* | Pu-PT2 | 4 | silB | S25105_KC:i:10584049 | 16948 | 18237 | - | Cu(+)/Ag(+) efflux RND transport | plus | STRESS | METAL | COPPER/SILVER | COPPER/SILVER | BLASTX | 430 | 430 | 100 | 96,05 | 430 | AAD11748.1 | Cu(+)/Ag(+) efflux RND transporter periplasmic adaptor subunit Si |
| 17444_plasmid_0 | *Phytobacter ursingii* | Pu-PT2 | 4 | silF | S25105_KC:i:10584049 | 18354 | 18704 | - | Cu(+)/Ag(+) efflux RND transport | plus | STRESS | METAL | COPPER/SILVER | COPPER/SILVER | BLASTX | 117 | 117 | 100 | 96,58 | 117 | KGL71342.1 | Cu(+)/Ag(+) efflux RND transporter periplasmic metallochaperone |
| 17444_plasmid_0 | *Phytobacter ursingii* | Pu-PT2 | 4 | silC | S25105_KC:i:10584049 | 18737 | 20119 | - | Cu(+)/Ag(+) efflux RND transport | plus | STRESS | METAL | COPPER/SILVER | COPPER/SILVER | BLASTX | 461 | 461 | 100 | 96,75 | 461 | SPD-PT96884.1 | Cu(+)/Ag(+) efflux RND transporter outer membrane channel SilC |
| 17444_plasmid_0 | *Phytobacter ursingii* | Pu-PT2 | 4 | silR | S25105_KC:i:10584049 | 20309 | 20986 | + | copper/silver response regulator | plus | STRESS | METAL | COPPER/SILVER | COPPER/SILVER | BLASTX | 226 | 226 | 100 | 97,79 | 226 | SPD-PT96883.1 | copper/silver response regulator transcription factor SilR |
| 17444_plasmid_0 | *Phytobacter ursingii* | Pu-PT2 | 4 | silS | S25105_KC:i:10584049 | 20982 | 22451 | + | copper/silver sensor histidine kina | plus | STRESS | METAL | COPPER/SILVER | COPPER/SILVER | BLASTX | 490 | 491 | 99,8 | 98,98 | 490 | SPD-PT96882.1 | copper/silver sensor histidine kinase SilS |
| 17444_plasmid_0 | *Phytobacter ursingii* | Pu-PT2 | 4 | arsB | S25754_KC:i:4902147 | 1 | 714 | - | arsenite efflux transporter membr | plus | STRESS | METAL | ARSENIC | ARSENITE | PARTIAL_CO | 238 | 429 | 55,48 | 98,32 | 238 | BAA24823.1 | arsenite efflux transporter membrane subunit ArsB |
| 17444_plasmid_0 | *Phytobacter ursingii* | Pu-PT2 | 4 | arsA | S25754_KC:i:4902147 | 766 | 2514 | - | arsenite efflux transporter ATPase | plus | STRESS | METAL | ARSENIC | ARSENITE | BLASTX | 583 | 583 | 100 | 98,97 | 583 | AAB09626.1 | arsenite efflux transporter ATPase subunit ArsA |
| 17444_plasmid_0 | *Phytobacter ursingii* | Pu-PT2 | 4 | arsD | S25754_KC:i:4902147 | 2535 | 2894 | - | arsenite efflux transporter metallc | plus | STRESS | METAL | ARSENIC | ARSENITE | BLASTX | 120 | 120 | 100 | 98,33 | 120 | AAB09625.1 | arsenite efflux transporter metallochaperone ArsD |
| 17444_plasmid_0 | *Phytobacter ursingii* | Pu-PT2 | 4 | arsR | S25754_KC:i:4902147 | 2945 | 3295 | - | As(III)-sensing metalloregulatory | plus | STRESS | METAL | ARSENIC | ARSENIC | EXACTX | 117 | 117 | 100 | 100 | 117 | AAB09624.1 | As(III)-sensing metalloregulatory transcriptional repressor ArsR |
| 17444_plasmid_0 | *Phytobacter ursingii* | Pu-PT2 | 4 | ncrA | S26154_KC:i:4507886 | 8605 | 9900 | + | Metal Resistance | plus | STRESS | METAL | NICKEL | NICKEL | EXACTX | 432 | 432 | 100 | 100 | 432 | ABF61434.1 | Metal Resistance |
| 17444_plasmid_0 | *Phytobacter ursingii* | Pu-PT2 | 4 | ncrB | S26154_KC:i:4507886 | 10009 | 10275 | + | nickel-sensing transcriptional rep | plus | STRESS | METAL | NICKEL | NICKEL | EXACTX | 89 | 89 | 100 | 100 | 89 | ABF61435.1 | nickel-sensing transcriptional repressor NcrB |
| 17444_plasmid_0 | *Phytobacter ursingii* | Pu-PT2 | 4 | ncrC | S26154_KC:i:4507886 | 10291 | 11418 | + | Ni(II)/Co(II) efflux transporter perr | plus | STRESS | METAL | COPPER/NICKEL | COPPER/NICKEL | EXACTX | 376 | 376 | 100 | 100 | 376 | ADF64798.1 | Ni(II)/Co(II) efflux transporter permease subunit NcrC |
| 17444_plasmid_0 | *Phytobacter ursingii* | Pu-PT2 | 4 | ncrY | S26154_KC:i:4507886 | 11583 | 12002 | + | nickel resistance OB fold protein | plus | STRESS | METAL | NICKEL | NICKEL | EXACTX | 140 | 140 | 100 | 100 | 140 | ABF61437.1 | nickel resistance OB fold protein NcrY |
| 17458_chromosome | *Phytobacter diazotrophicus* | PD-PT1 | | arsC | S11734_KC:i:8579157 | 36873 | 37295 | - | glutaredoxin-dependent arsenate | plus | STRESS | METAL | ARSENIC | ARSENATE | BLASTX | 141 | 141 | 100 | 92,2 | 141 | BAA24824.1 | glutaredoxin-dependent arsenate reductase |
| 17458_chromosome | *Phytobacter diazotrophicus* | PD-PT1 | | silS | S15239_KC:i:2906135 | 5103 | 6572 | - | copper/silver sensor histidine kina | plus | STRESS | METAL | COPPER/SILVER | COPPER/SILVER | BLASTX | 490 | 491 | 99,8 | 98,78 | 490 | SPD-PT96882.1 | copper/silver sensor histidine kinase SilS |
| 17458_chromosome | *Phytobacter diazotrophicus* | PD-PT1 | | silR | S15239_KC:i:2906135 | 6568 | 7245 | - | copper/silver response regulator | plus | STRESS | METAL | COPPER/SILVER | COPPER/SILVER | BLASTX | 226 | 226 | 100 | 97,79 | 226 | SPD-PT96883.1 | copper/silver response regulator transcription factor SilR |
| 17458_chromosome | *Phytobacter diazotrophicus* | PD-PT1 | | silC | S15239_KC:i:2906135 | 7435 | 8817 | + | Cu(+)/Ag(+) efflux RND transport | plus | STRESS | METAL | COPPER/SILVER | COPPER/SILVER | BLASTX | 461 | 461 | 100 | 96,96 | 461 | SPD-PT96884.1 | Cu(+)/Ag(+) efflux RND transporter outer membrane channel SilC |
| 17458_chromosome | *Phytobacter diazotrophicus* | PD-PT1 | | silF | S15239_KC:i:2906135 | 8850 | 9200 | + | Cu(+)/Ag(+) efflux RND transport | plus | STRESS | METAL | COPPER/SILVER | COPPER/SILVER | BLASTX | 117 | 117 | 100 | 96,58 | 117 | KGL71342.1 | Cu(+)/Ag(+) efflux RND transporter periplasmic metallochaperone |
| 17458_chromosome | *Phytobacter diazotrophicus* | PD-PT1 | | silB | S15239_KC:i:2906135 | 9317 | 10606 | + | Cu(+)/Ag(+) efflux RND transport | plus | STRESS | METAL | COPPER/SILVER | COPPER/SILVER | BLASTX | 430 | 430 | 100 | 96,28 | 430 | AAD11748.1 | Cu(+)/Ag(+) efflux RND transporter periplasmic adaptor subunit Si |
| 17458_chromosome | *Phytobacter diazotrophicus* | PD-PT1 | | silA | S15239_KC:i:2906135 | 10620 | 13763 | + | Cu(+)/Ag(+) efflux RND transport | plus | STRESS | METAL | COPPER/SILVER | COPPER/SILVER | BLASTX | 1048 | 1048 | 100 | 99,33 | 1048 | AAD11749.1 | Cu(+)/Ag(+) efflux RND transporter permease subunit SilA |
| 17458_chromosome | *Phytobacter diazotrophicus* | PD-PT1 | | silP | S15239_KC:i:2906135 | 14391 | 16859 | + | Ag(+)-translocating P-type ATPas | plus | STRESS | METAL | SILVER | SILVER | BLASTX | 823 | 824 | 100 | 98,3 | 824 | AAD11750.1 | Ag(+)-translocating P-type ATPase SilP |
| 17458_chromosome | *Phytobacter diazotrophicus* | PD-PT1 | | pcoA | S15239_KC:i:2906135 | 18844 | 20658 | + | multicopper oxidase PcoA | plus | STRESS | METAL | COPPER | COPPER | EXACTX | 605 | 605 | 100 | 100 | 605 | CAA58525.1 | multicopper oxidase PcoA |
| 17458_chromosome | *Phytobacter diazotrophicus* | PD-PT1 | | pcoB | S15239_KC:i:2906135 | 20667 | 21554 | + | copper-binding protein PcoB | plus | STRESS | METAL | COPPER | COPPER | EXACTX | 296 | 296 | 100 | 100 | 296 | CAA58526.1 | copper-binding protein PcoB |
| 17458_chromosome | *Phytobacter diazotrophicus* | PD-PT1 | | pcoC | S15239_KC:i:2906135 | 21597 | 21974 | + | copper resistance system metallc | plus | STRESS | METAL | COPPER | COPPER | EXACTX | 126 | 126 | 100 | 100 | 126 | CAA58527.1 | copper resistance system metallochaperone PcoC |
| 17458_chromosome | *Phytobacter diazotrophicus* | PD-PT1 | | pcoD | S15239_KC:i:2906135 | 21982 | 22908 | + | copper resistance inner membran | plus | STRESS | METAL | COPPER | COPPER | BLASTX | 309 | 309 | 100 | 99,68 | 309 | CAA58528.1 | copper resistance inner membrane protein PcoD |
| 17458_chromosome | *Phytobacter diazotrophicus* | PD-PT1 | | pcoR | S15239_KC:i:2906135 | 22966 | 23643 | + | copper response regulator transc | plus | STRESS | METAL | COPPER | COPPER | BLASTX | 226 | 226 | 100 | 99,56 | 226 | CAA58529.1 | copper response regulator transcription factor PcoR |
| 17458_chromosome | *Phytobacter diazotrophicus* | PD-PT1 | | pcoS | S15239_KC:i:2906135 | 23643 | 25040 | + | copper resistance membrane spa | plus | STRESS | METAL | COPPER | COPPER | BLASTX | 466 | 466 | 100 | 98,71 | 466 | CAA58530.1 | copper resistance membrane spanning protein PcoS |
| 17458_chromosome | *Phytobacter diazotrophicus* | PD-PT1 | | fieF | S16659_KC:i:18061703 | 63674 | 64549 | - | CDF family cation-efflux transpor | plus | STRESS | METAL | NA | NA | BLASTX | 292 | 300 | 97,33 | 88,36 | 292 | BAE77395.1 | CDF family cation-efflux transporter FieF |
| 17458_chromosome | *Phytobacter diazotrophicus* | PD-PT1 | | oqxB | S17241_KC:i:1515822 | 3691 | 6840 | - | multidrug efflux RND transporter | core | AMR | AMR | PHENICOL/QUINOLO | PHENICOL/QUINOL | BLASTX | 1050 | 1050 | 100 | 97,05 | 1050 | WP_004174783. | multidrug efflux RND transporter permease subunit OqxB5 |
| 17458_chromosome | *Phytobacter diazotrophicus* | PD-PT1 | | oqxA | S17241_KC:i:1515822 | 6867 | 8039 | - | multidrug efflux RND transporter | core | AMR | AMR | PHENICOL/QUINOLO | PHENICOL/QUINOL | BLASTX | 391 | 391 | 100 | 90,54 | 391 | WP_002914189. | multidrug efflux RND transporter periplasmic adaptor subunit Oqx |
| 17458_plasmid_0 | *Phytobacter diazotrophicus* | PD-PT1 | 1 | sul1 | S13456_KC:i:383196 | 28 | 864 | - | sulfonamide-resistant dihydropte | core | AMR | AMR | SULFONAMIDE | SULFONAMIDE | EXACTX | 279 | 279 | 100 | 100 | 279 | WP_000259031. | sulfonamide-resistant dihydropteroate synthase Sul1 |
| 17458_plasmid_0 | *Phytobacter diazotrophicus* | PD-PT1 | 1 | qacE | S13456_KC:i:383196 | 861 | 1133 | - | quaternary ammonium compound | core | STRESS | BIOCIDE | QUATERNARY AMM | QUATERNARY AMM | PARTIAL_CO | 91 | 115 | 79,13 | 100 | 91 | WP_000679427. | quaternary ammonium compound efflux SMR transporter QacE de |
| 17458_plasmid_0 | *Phytobacter diazotrophicus* | PD-PT1 | 1 | blaTEM-1 | S14473_KC:i:4126758 | 7947 | 8804 | + | broad-spectrum class A beta-lacta | core | AMR | AMR | BETA-LACTAM | BETA-LACTAM | ALLELEX | 286 | 286 | 100 | 100 | 286 | WP_000027057. | broad-spectrum class A beta-lactamase TEM-1 |
| 17458_plasmid_0 | *Phytobacter diazotrophicus* | PD-PT1 | 1 | merR | S14473_KC:i:4126758 | 15403 | 15828 | - | mercury resistance transcriptiona | plus | STRESS | METAL | MERCURY | MERCURY | BLASTX | 142 | 144 | 98,61 | 92,96 | 142 | CAA77320.1 | mercury resistance transcriptional regulator MerR |
| 17458_plasmid_0 | *Phytobacter diazotrophicus* | PD-PT1 | 1 | merT | S14473_KC:i:4126758 | 15918 | 16262 | + | mercuric transport protein MerT | plus | STRESS | METAL | MERCURY | MERCURY | BLASTX | 115 | 116 | 99,14 | 99,13 | 115 | CAA70196.1 | mercuric transport protein MerT |
| 17458_plasmid_0 | *Phytobacter diazotrophicus* | PD-PT1 | 1 | merA | S14473_KC:i:4126758 | 17048 | 18730 | + | mercury(II) reductase | plus | STRESS | METAL | MERCURY | MERCURY | BLASTX | 561 | 561 | 100 | 93,05 | 561 | ACU65296.1 | mercury(II) reductase |
| 17458_plasmid_0 | *Phytobacter diazotrophicus* | PD-PT1 | 1 | merD | S14473_KC:i:4126758 | 18751 | 19113 | + | mercury resistance co-regulator M | plus | STRESS | METAL | MERCURY | MERCURY | BLASTX | 121 | 121 | 100 | 90,08 | 121 | AAC38221.1 | mercury resistance co-regulator MerD |
| 17458_plasmid_0 | *Phytobacter diazotrophicus* | PD-PT1 | 1 | merE | S14473_KC:i:4126758 | 19113 | 19346 | + | broad-spectrum mercury transpo | plus | STRESS | METAL | MERCURY | MERCURY | BLASTX | 78 | 78 | 100 | 96,15 | 78 | AAC38236.1 | broad-spectrum mercury transporter MerE |
| 17458_plasmid_0 | *Phytobacter diazotrophicus* | PD-PT1 | 1 | ere(A) | S16731_KC:i:1446542 | 334 | 1371 | - | EreA family erythromycin esteras | core | AMR | AMR | MACROLIDE | ERYTHROMYCIN | PARTIALX | 346 | 408 | 84,8 | 100 | 346 | WP_021566672. | EreA family erythromycin esterase |
| 17458_plasmid_0 | *Phytobacter diazotrophicus* | PD-PT1 | 1 | arr | S16731_KC:i:1446542 | 2255 | 2665 | - | NAD(+)--rifampin ADP-ribosyltran | core | AMR | AMR | RIFAMYCIN | RIFAMYCIN | EXACTX | 137 | 137 | 100 | 100 | 137 | WP_012695486. | NAD(+)--rifampin ADP-ribosyltransferase |
| 17458_plasmid_0 | *Phytobacter diazotrophicus* | PD-PT1 | 1 | aac(3)-IIg | S16731_KC:i:1446542 | 2796 | 3602 | - | aminoglycoside N-acetyltransfera | core | AMR | AMR | AMINOGLYCOSIDE | GENTAMICIN | EXACTX | 269 | 269 | 100 | 100 | 269 | WP_012695485. | aminoglycoside N-acetyltransferase AAC(3)-IIg |
| 17458_plasmid_0 | *Phytobacter diazotrophicus* | PD-PT1 | 1 | aac(6')-IIc | S16731_KC:i:1446542 | 5690 | 6268 | - | aminoglycoside N-acetyltransfera | core | AMR | AMR | AMINOGLYCOSIDE | GENTAMICIN/KANA | EXACTX | 193 | 193 | 100 | 100 | 193 | WP_012695484. | aminoglycoside N-acetyltransferase AAC(6')-IIc |
| 17458_plasmid_0 | *Phytobacter diazotrophicus* | PD-PT1 | 1 | qnrB4 | S7964_KC:i:2839247 | 8774 | 9415 | - | quinolone resistance pentapeptid | core | AMR | AMR | QUINOLONE | QUINOLONE | ALLELEX | 214 | 214 | 100 | 100 | 214 | WP_017900990. | quinolone resistance pentapeptide repeat protein QnrB4 |
| 17458_plasmid_0 | *Phytobacter diazotrophicus* | PD-PT1 | 1 | blaDHA-7 | S7964_KC:i:2839247 | 13542 | 14678 | - | extended-spectrum class C beta- | core | AMR | AMR | BETA-LACTAM | CEPHALOSPORIN | ALLELEX | 379 | 379 | 100 | 100 | 379 | WP_058648119. | extended-spectrum class C beta-lactamase DHA-7 |

| | | | | | | | | | | | | | | | | | | | | | | |
|---|---|---|---|---|---|---|---|---|---|---|---|---|---|---|---|---|---|---|---|---|---|---|
| 17458_plasmid_0 | *Phytobacter diazotrophicus* | PD-PT1 | 1 | blaSHV-12 | S9308_KC:i:806076 | 3607 | 4464 | - | extended-spectrum class A beta-l | core | AMR | AMR | BETA-LACTAM | CEFIDEROCOL/CEF | ALLELEX | 286 | 286 | 100 | 100 | 286 | WP_002904004. | extended-spectrum class A beta-lactamase SHV-12 |
| 17496_chromosome | *Phytobacter ursingii* | Pu-PT2 | | arsR | contig_1 | 2368159 | 2368506 | + | As(III)-sensing metalloregulatory | plus | STRESS | METAL | ARSENIC | ARSENIC | BLASTX | 116 | 116 | 100 | 88,79 | 116 | AET17094.1 | As(III)-sensing metalloregulatory transcriptional repressor ArsR |
| 17496_chromosome | *Phytobacter ursingii* | Pu-PT2 | | arsD | contig_1 | 2368557 | 2368916 | + | arsenite efflux transporter metallo | plus | STRESS | METAL | ARSENIC | ARSENITE | BLASTX | 120 | 120 | 100 | 91,67 | 120 | AAB09625.1 | arsenite efflux transporter metallochaperone ArsD |
| 17496_chromosome | *Phytobacter ursingii* | Pu-PT2 | | arsA | contig_1 | 2368937 | 2370682 | + | arsenite efflux transporter ATPase | plus | STRESS | METAL | ARSENIC | ARSENITE | BLASTX | 582 | 583 | 99,83 | 93,99 | 582 | BAA24822.1 | arsenite efflux transporter ATPase subunit ArsA |
| 17496_chromosome | *Phytobacter ursingii* | Pu-PT2 | | arsB | contig_1 | 2370736 | 2372022 | + | arsenite efflux transporter membr | plus | STRESS | METAL | ARSENIC | ARSENITE | BLASTX | 429 | 429 | 100 | 96,27 | 429 | BAA24823.1 | arsenite efflux transporter membrane subunit ArsB |
| 17496_chromosome | *Phytobacter ursingii* | Pu-PT2 | | arsC | contig_1 | 2372038 | 2372460 | + | glutaredoxin-dependent arsenate | plus | STRESS | METAL | ARSENIC | ARSENATE | BLASTX | 141 | 141 | 100 | 95,04 | 141 | BAA24824.1 | glutaredoxin-dependent arsenate reductase |
| 17496_chromosome | *Phytobacter ursingii* | Pu-PT2 | | oqxB | contig_1 | 2399807 | 2402956 | - | multidrug efflux RND transporter | core | AMR | AMR | PHENICOL/QUINOLO | PHENICOL/QUINOL | BLASTX | 1050 | 1050 | 100 | 97,24 | 1050 | WP_004174783. | multidrug efflux RND transporter permease subunit OqxB5 |
| 17496_chromosome | *Phytobacter ursingii* | Pu-PT2 | | oqxA | contig_1 | 2402983 | 2404155 | - | multidrug efflux RND transporter | core | AMR | AMR | PHENICOL/QUINOLO | PHENICOL/QUINOL | BLASTX | 391 | 391 | 100 | 90,79 | 391 | WP_002914189. | multidrug efflux RND transporter periplasmic adaptor subunit OqxA |
| 17496_chromosome | *Phytobacter ursingii* | Pu-PT2 | | fieF | contig_1 | 5466212 | 5467084 | - | CDF family cation-efflux transpor | plus | STRESS | METAL | NA | NA | BLASTX | 291 | 300 | 97 | 87,97 | 291 | BAB89353.1 | CDF family cation-efflux transporter FieF |
| 17496_plasmid_AA831 | *Phytobacter ursingii* | Pu-PT2 | 4 | arsR | contig_2 | 5345 | 5695 | + | As(III)-sensing metalloregulatory | plus | STRESS | METAL | ARSENIC | ARSENIC | EXACTX | 117 | 117 | 100 | 100 | 117 | AAB09624.1 | As(III)-sensing metalloregulatory transcriptional repressor ArsR |
| 17496_plasmid_AA831 | *Phytobacter ursingii* | Pu-PT2 | 4 | arsD | contig_2 | 5746 | 6105 | + | arsenite efflux transporter metallo | plus | STRESS | METAL | ARSENIC | ARSENITE | BLASTX | 120 | 120 | 100 | 98,33 | 120 | AAB09625.1 | arsenite efflux transporter metallochaperone ArsD |
| 17496_plasmid_AA831 | *Phytobacter ursingii* | Pu-PT2 | 4 | arsA | contig_2 | 6126 | 7874 | + | arsenite efflux transporter ATPase | plus | STRESS | METAL | ARSENIC | ARSENITE | BLASTX | 583 | 583 | 100 | 98,97 | 583 | AAB09626.1 | arsenite efflux transporter ATPase subunit ArsA |
| 17496_plasmid_AA831 | *Phytobacter ursingii* | Pu-PT2 | 4 | arsB | contig_2 | 7926 | 9212 | + | arsenite efflux transporter membr | plus | STRESS | METAL | ARSENIC | ARSENITE | BLASTX | 429 | 429 | 100 | 98,37 | 429 | BAA24823.1 | arsenite efflux transporter membrane subunit ArsB |
| 17496_plasmid_AA831 | *Phytobacter ursingii* | Pu-PT2 | 4 | arsC | contig_2 | 9228 | 9650 | + | glutaredoxin-dependent arsenate | plus | STRESS | METAL | ARSENIC | ARSENATE | BLASTX | 141 | 141 | 100 | 99,29 | 141 | AAB09628.1 | glutaredoxin-dependent arsenate reductase |
| 17496_plasmid_AA831 | *Phytobacter ursingii* | Pu-PT2 | 4 | merE | contig_2 | 18966 | 19199 | - | broad-spectrum mercury transpor | plus | STRESS | METAL | MERCURY | MERCURY | EXACTX | 78 | 78 | 100 | 100 | 78 | AAC38236.1 | broad-spectrum mercury transporter MerE |
| 17496_plasmid_AA831 | *Phytobacter ursingii* | Pu-PT2 | 4 | merD | contig_2 | 19199 | 19561 | - | mercury resistance co-regulator M | plus | STRESS | METAL | MERCURY | MERCURY | BLASTX | 121 | 121 | 100 | 98,35 | 121 | AAC38221.1 | mercury resistance co-regulator MerD |
| 17496_plasmid_AA831 | *Phytobacter ursingii* | Pu-PT2 | 4 | merF | contig_2 | 21224 | 21466 | - | mercury resistance system transp | plus | STRESS | METAL | MERCURY | MERCURY | EXACTX | 81 | 81 | 100 | 100 | 81 | ABA25986.1 | mercury resistance system transport protein MerF |
| 17496_plasmid_AA831 | *Phytobacter ursingii* | Pu-PT2 | 4 | merP | contig_2 | 21475 | 21744 | - | mercury resistance system peripl | plus | STRESS | METAL | MERCURY | MERCURY | BLASTX | 90 | 91 | 98,9 | 93,33 | 90 | AAA98223.1 | mercury resistance system periplasmic binding protein MerP |
| 17496_plasmid_AA831 | *Phytobacter ursingii* | Pu-PT2 | 4 | merT | contig_2 | 21763 | 22110 | - | mercuric transport protein MerT | plus | STRESS | METAL | MERCURY | MERCURY | BLASTX | 116 | 116 | 100 | 93,97 | 116 | AAA98222.1 | mercuric transport protein MerT |
| 17496_plasmid_AA831 | *Phytobacter ursingii* | Pu-PT2 | 4 | merR | contig_2 | 22182 | 22613 | + | mercury resistance transcriptiona | plus | STRESS | METAL | MERCURY | MERCURY | BLASTX | 144 | 144 | 100 | 94,44 | 144 | AAC38229.1 | mercury resistance transcriptional regulator MerR |
| 17496_plasmid_AA831 | *Phytobacter ursingii* | Pu-PT2 | 4 | pcoS | contig_2 | 46660 | 48057 | - | copper resistance membrane spa | plus | STRESS | METAL | COPPER | COPPER | BLASTX | 466 | 466 | 100 | 98,71 | 466 | CAA58530.1 | copper resistance membrane spanning protein PcoS |
| 17496_plasmid_AA831 | *Phytobacter ursingii* | Pu-PT2 | 4 | pcoR | contig_2 | 48057 | 48734 | - | copper response regulator transc | plus | STRESS | METAL | COPPER | COPPER | EXACTX | 226 | 226 | 100 | 100 | 226 | CAA58529.1 | copper response regulator transcription factor PcoR |
| 17496_plasmid_AA831 | *Phytobacter ursingii* | Pu-PT2 | 4 | pcoD | contig_2 | 48792 | 49718 | - | copper resistance inner membran | plus | STRESS | METAL | COPPER | COPPER | EXACTX | 309 | 309 | 100 | 100 | 309 | CAA58528.1 | copper resistance inner membrane protein PcoD |
| 17496_plasmid_AA831 | *Phytobacter ursingii* | Pu-PT2 | 4 | pcoC | contig_2 | 49726 | 50103 | - | copper resistance system metallo | plus | STRESS | METAL | COPPER | COPPER | EXACTX | 126 | 126 | 100 | 100 | 126 | CAA58527.1 | copper resistance system metallochaperone PcoC |
| 17496_plasmid_AA831 | *Phytobacter ursingii* | Pu-PT2 | 4 | pcoB | contig_2 | 50146 | 51033 | - | copper-binding protein PcoB | plus | STRESS | METAL | COPPER | COPPER | BLASTX | 296 | 296 | 100 | 99,66 | 296 | CAA58526.1 | copper-binding protein PcoB |
| 17496_plasmid_AA831 | *Phytobacter ursingii* | Pu-PT2 | 4 | pcoA | contig_2 | 51042 | 52856 | - | multicopper oxidase PcoA | plus | STRESS | METAL | COPPER | COPPER | EXACTX | 605 | 605 | 100 | 100 | 605 | CAA58525.1 | multicopper oxidase PcoA |
| 17496_plasmid_AA831 | *Phytobacter ursingii* | Pu-PT2 | 4 | silP | contig_2 | 54841 | 57309 | - | Ag(+)-translocating P-type ATPas | plus | STRESS | METAL | SILVER | SILVER | BLASTX | 823 | 824 | 100 | 97,21 | 824 | AAD11750.1 | Ag(+)-translocating P-type ATPase SilP |
| 17496_plasmid_AA831 | *Phytobacter ursingii* | Pu-PT2 | 4 | silA | contig_2 | 57937 | 61080 | - | Cu(+)/Ag(+) efflux RND transport | plus | STRESS | METAL | COPPER/SILVER | COPPER/SILVER | BLASTX | 1048 | 1048 | 100 | 99,14 | 1048 | AAD11749.1 | Cu(+)/Ag(+) efflux RND transporter permease subunit SilA |
| 17496_plasmid_AA831 | *Phytobacter ursingii* | Pu-PT2 | 4 | silB | contig_2 | 61094 | 62383 | - | Cu(+)/Ag(+) efflux RND transport | plus | STRESS | METAL | COPPER/SILVER | COPPER/SILVER | BLASTX | 430 | 430 | 100 | 96,05 | 430 | AAD11748.1 | Cu(+)/Ag(+) efflux RND transporter periplasmic adaptor subunit Si |
| 17496_plasmid_AA831 | *Phytobacter ursingii* | Pu-PT2 | 4 | silF | contig_2 | 62500 | 62850 | - | Cu(+)/Ag(+) efflux RND transport | plus | STRESS | METAL | COPPER/SILVER | COPPER/SILVER | BLASTX | 117 | 117 | 100 | 96,58 | 117 | KGL71342.1 | Cu(+)/Ag(+) efflux RND transporter periplasmic metallochaperone |
| 17496_plasmid_AA831 | *Phytobacter ursingii* | Pu-PT2 | 4 | silC | contig_2 | 62883 | 64265 | - | Cu(+)/Ag(+) efflux RND transport | plus | STRESS | METAL | COPPER/SILVER | COPPER/SILVER | BLASTX | 461 | 461 | 100 | 96,75 | 461 | SPD-PT96884.1 | Cu(+)/Ag(+) efflux RND transporter outer membrane channel SilC |
| 17496_plasmid_AA831 | *Phytobacter ursingii* | Pu-PT2 | 4 | silR | contig_2 | 64455 | 65132 | + | copper/silver response regulator | plus | STRESS | METAL | COPPER/SILVER | COPPER/SILVER | BLASTX | 226 | 226 | 100 | 97,79 | 226 | SPD-PT96883.1 | copper/silver response regulator transcription factor SilR |
| 17496_plasmid_AA831 | *Phytobacter ursingii* | Pu-PT2 | 4 | silS | contig_2 | 65128 | 66597 | + | copper/silver sensor histidine kina | plus | STRESS | METAL | COPPER/SILVER | COPPER/SILVER | BLASTX | 490 | 491 | 99,8 | 98,98 | 490 | SPD-PT96882.1 | copper/silver sensor histidine kinase SilS |
| 17496_plasmid_AA831 | *Phytobacter ursingii* | Pu-PT2 | 4 | ncrY | contig_2 | 94875 | 95294 | - | nickel resistance OB fold protein | plus | STRESS | METAL | NICKEL | NICKEL | EXACTX | 140 | 140 | 100 | 100 | 140 | ABF61437.1 | nickel resistance OB fold protein NcrY |
| 17496_plasmid_AA831 | *Phytobacter ursingii* | Pu-PT2 | 4 | ncrC | contig_2 | 95459 | 96586 | - | Ni(II)/Co(II) efflux transporter perm | plus | STRESS | METAL | COPPER/NICKEL | COPPER/NICKEL | EXACTX | 376 | 376 | 100 | 100 | 376 | ADF64798.1 | Ni(II)/Co(II) efflux transporter permease subunit NcrC |
| 17496_plasmid_AA831 | *Phytobacter ursingii* | Pu-PT2 | 4 | ncrB | contig_2 | 96602 | 96868 | - | nickel-sensing transcriptional rep | plus | STRESS | METAL | NICKEL | NICKEL | EXACTX | 89 | 89 | 100 | 100 | 89 | ABF61435.1 | nickel-sensing transcriptional repressor NcrB |
| 17496_plasmid_AA831 | *Phytobacter ursingii* | Pu-PT2 | 4 | ncrA | contig_2 | 96977 | 98272 | - | Metal Resistance | plus | STRESS | METAL | NICKEL | NICKEL | EXACTX | 432 | 432 | 100 | 100 | 432 | ABF61434.1 | Metal Resistance |
| 17614_chromosome | *Phytobacter diazotrophicus* | PD-PT2 | | arsC | S11586_KC:i:7084745 | 41403 | 41825 | + | glutaredoxin-dependent arsenate | plus | STRESS | METAL | ARSENIC | ARSENATE | BLASTX | 141 | 141 | 100 | 92,2 | 141 | BAA24824.1 | glutaredoxin-dependent arsenate reductase |
| 17614_chromosome | *Phytobacter diazotrophicus* | PD-PT2 | | ncrA | S27655_KC:i:26813375 | 144385 | 145680 | + | Metal Resistance | plus | STRESS | METAL | NICKEL | NICKEL | EXACTX | 432 | 432 | 100 | 100 | 432 | ABF61434.1 | Metal Resistance |
| 17614_chromosome | *Phytobacter diazotrophicus* | PD-PT2 | | ncrB | S27655_KC:i:26813375 | 145789 | 146055 | + | nickel-sensing transcriptional rep | plus | STRESS | METAL | NICKEL | NICKEL | EXACTX | 89 | 89 | 100 | 100 | 89 | ABF61435.1 | nickel-sensing transcriptional repressor NcrB |
| 17614_chromosome | *Phytobacter diazotrophicus* | PD-PT2 | | ncrC | S27655_KC:i:26813375 | 146071 | 147198 | + | Ni(II)/Co(II) efflux transporter perm | plus | STRESS | METAL | COPPER/NICKEL | COPPER/NICKEL | EXACTX | 376 | 376 | 100 | 100 | 376 | ADF64798.1 | Ni(II)/Co(II) efflux transporter permease subunit NcrC |
| 17614_chromosome | *Phytobacter diazotrophicus* | PD-PT2 | | ncrY | S27655_KC:i:26813375 | 147363 | 147782 | + | nickel resistance OB fold protein | plus | STRESS | METAL | NICKEL | NICKEL | EXACTX | 140 | 140 | 100 | 100 | 140 | ABF61437.1 | nickel resistance OB fold protein NcrY |
| 17614_chromosome | *Phytobacter diazotrophicus* | PD-PT2 | | oqxA | S28279_KC:i:20399773 | 195401 | 196573 | + | multidrug efflux RND transporter | core | AMR | AMR | PHENICOL/QUINOLO | PHENICOL/QUINOL | BLASTX | 391 | 391 | 100 | 90,54 | 391 | WP_002914189. | multidrug efflux RND transporter periplasmic adaptor subunit OqxA |
| 17614_chromosome | *Phytobacter diazotrophicus* | PD-PT2 | | oqxB | S28279_KC:i:20399773 | 196600 | 199749 | + | multidrug efflux RND transporter | core | AMR | AMR | PHENICOL/QUINOLO | PHENICOL/QUINOL | BLASTX | 1050 | 1050 | 100 | 97,05 | 1050 | WP_004174783. | multidrug efflux RND transporter permease subunit OqxB5 |
| 17614_chromosome | *Phytobacter diazotrophicus* | PD-PT2 | | fieF | S31546_KC:i:11660209 | 66655 | 67530 | - | CDF family cation-efflux transpor | plus | STRESS | METAL | NA | NA | BLASTX | 292 | 300 | 97,33 | 88,36 | 292 | BAE77395.1 | CDF family cation-efflux transporter FieF |
| 17614_chromosome | *Phytobacter diazotrophicus* | PD-PT2 | | silE | S4900_KC:i:2077091 | 1029 | 1457 | - | silver-binding protein SilE | plus | STRESS | METAL | SILVER | SILVER | BLASTX | 143 | 143 | 100 | 92,31 | 143 | AAD11743.1 | silver-binding protein SilE |
| 17614_chromosome | *Phytobacter diazotrophicus* | PD-PT2 | | silS | S4900_KC:i:2077091 | 1711 | 3183 | - | copper/silver sensor histidine kina | plus | STRESS | METAL | COPPER/SILVER | COPPER/SILVER | BLASTX | 491 | 491 | 100 | 99,19 | 491 | SPD-PT96882.1 | copper/silver sensor histidine kinase SilS |
| 17614_chromosome | *Phytobacter diazotrophicus* | PD-PT2 | | silR | S4900_KC:i:2077091 | 3179 | 3856 | - | copper/silver response regulator | plus | STRESS | METAL | COPPER/SILVER | COPPER/SILVER | EXACTX | 226 | 226 | 100 | 100 | 226 | SPD-PT96883.1 | copper/silver response regulator transcription factor SilR |
| 17614_chromosome | *Phytobacter diazotrophicus* | PD-PT2 | | silC | S4900_KC:i:2077091 | 4046 | 5428 | + | Cu(+)/Ag(+) efflux RND transport | plus | STRESS | METAL | COPPER/SILVER | COPPER/SILVER | EXACTX | 461 | 461 | 100 | 100 | 461 | SPD-PT96884.1 | Cu(+)/Ag(+) efflux RND transporter outer membrane channel SilC |
| 17614_chromosome | *Phytobacter diazotrophicus* | PD-PT2 | | silF | S4900_KC:i:2077091 | 5460 | 5810 | + | Cu(+)/Ag(+) efflux RND transport | plus | STRESS | METAL | COPPER/SILVER | COPPER/SILVER | BLASTX | 117 | 117 | 100 | 98,29 | 117 | KGL71342.1 | Cu(+)/Ag(+) efflux RND transporter periplasmic metallochaperone |
| 17614_chromosome | *Phytobacter diazotrophicus* | PD-PT2 | | silB | S4900_KC:i:2077091 | 5927 | 7216 | + | Cu(+)/Ag(+) efflux RND transport | plus | STRESS | METAL | COPPER/SILVER | COPPER/SILVER | BLASTX | 430 | 430 | 100 | 96,98 | 430 | AAD11748.1 | Cu(+)/Ag(+) efflux RND transporter periplasmic adaptor subunit Si |
| 17614_chromosome | *Phytobacter diazotrophicus* | PD-PT2 | | silA | S4900_KC:i:2077091 | 7230 | 10373 | + | Cu(+)/Ag(+) efflux RND transport | plus | STRESS | METAL | COPPER/SILVER | COPPER/SILVER | BLASTX | 1048 | 1048 | 100 | 99,24 | 1048 | AAD11749.1 | Cu(+)/Ag(+) efflux RND transporter permease subunit SilA |
| 17614_chromosome | *Phytobacter diazotrophicus* | PD-PT2 | | silP | S4900_KC:i:2077091 | 11001 | 13475 | + | Ag(+)-translocating P-type ATPas | plus | STRESS | METAL | SILVER | SILVER | BLASTX | 825 | 824 | 100 | 96,37 | 826 | AAD11750.1 | Ag(+)-translocating P-type ATPase SilP |
| 17614_chromosome | *Phytobacter diazotrophicus* | PD-PT2 | | pcoA | S4900_KC:i:2077091 | 15460 | 17274 | + | multicopper oxidase PcoA | plus | STRESS | METAL | COPPER | COPPER | EXACTX | 605 | 605 | 100 | 100 | 605 | CAA58525.1 | multicopper oxidase PcoA |
| 17614_chromosome | *Phytobacter diazotrophicus* | PD-PT2 | | pcoB | S4900_KC:i:2077091 | 17283 | 18170 | + | copper-binding protein PcoB | plus | STRESS | METAL | COPPER | COPPER | BLASTX | 296 | 296 | 100 | 99,66 | 296 | CAA58526.1 | copper-binding protein PcoB |
| 17614_chromosome | *Phytobacter diazotrophicus* | PD-PT2 | | pcoC | S4900_KC:i:2077091 | 18213 | 18590 | + | copper resistance system metallo | plus | STRESS | METAL | COPPER | COPPER | EXACTX | 126 | 126 | 100 | 100 | 126 | CAA58527.1 | copper resistance system metallochaperone PcoC |
| 17614_chromosome | *Phytobacter diazotrophicus* | PD-PT2 | | pcoD | S4900_KC:i:2077091 | 18598 | 19524 | + | copper resistance inner membran | plus | STRESS | METAL | COPPER | COPPER | EXACTX | 309 | 309 | 100 | 100 | 309 | CAA58528.1 | copper resistance inner membrane protein PcoD |
| 17614_chromosome | *Phytobacter diazotrophicus* | PD-PT2 | | pcoR | S4900_KC:i:2077091 | 19582 | 20259 | + | copper response regulator transc | plus | STRESS | METAL | COPPER | COPPER | EXACTX | 226 | 226 | 100 | 100 | 226 | CAA58529.1 | copper response regulator transcription factor PcoR |
| 17614_chromosome | *Phytobacter diazotrophicus* | PD-PT2 | | pcoS | S4900_KC:i:2077091 | 20259 | 21656 | + | copper resistance membrane spa | plus | STRESS | METAL | COPPER | COPPER | BLASTX | 466 | 466 | 100 | 98,71 | 466 | CAA58530.1 | copper resistance membrane spanning protein PcoS |
| 17956_chromosome | *Phytobacter diazotrophicus* | Pd-PT5 | | fieF | contig_1 | 1912474 | 1913349 | - | CDF family cation-efflux transpor | plus | STRESS | METAL | NA | NA | BLASTX | 292 | 300 | 97,33 | 88,36 | 292 | BAE77395.1 | CDF family cation-efflux transporter FieF |
| 17956_chromosome | *Phytobacter diazotrophicus* | Pd-PT5 | | arsC | contig_1 | 4751029 | 4751451 | + | glutaredoxin-dependent arsenate | plus | STRESS | METAL | ARSENIC | ARSENATE | BLASTX | 141 | 141 | 100 | 92,2 | 141 | BAA24824.1 | glutaredoxin-dependent arsenate reductase |
| 17956_chromosome | *Phytobacter diazotrophicus* | Pd-PT5 | | oqxA | contig_2 | 801757 | 802929 | + | multidrug efflux RND transporter | core | AMR | AMR | PHENICOL/QUINOLO | PHENICOL/QUINOL | BLASTX | 391 | 391 | 100 | 90,54 | 391 | WP_002914189. | multidrug efflux RND transporter periplasmic adaptor subunit OqxA |
| 17956_chromosome | *Phytobacter diazotrophicus* | Pd-PT5 | | oqxB | contig_2 | 802956 | 806105 | + | multidrug efflux RND transporter | core | AMR | AMR | PHENICOL/QUINOLO | PHENICOL/QUINOL | BLASTX | 1050 | 1050 | 100 | 96,95 | 1050 | WP_004174783. | multidrug efflux RND transporter permease subunit OqxB5 |
| 17956_plasmid_novel_85786f65 | *Phytobacter diazotrophicus* | Pd-PT5 | 34 | merR | contig_4 | 10741 | 11151 | - | mercury resistance transcriptiona | plus | STRESS | METAL | MERCURY | MERCURY | BLASTX | 137 | 144 | 95,14 | 94,16 | 137 | AAC38229.1 | mercury resistance transcriptional regulator MerR |
| 17956_plasmid_novel_85786f65 | *Phytobacter diazotrophicus* | Pd-PT5 | 34 | merT | contig_4 | 11223 | 11570 | + | mercuric transport protein MerT | plus | STRESS | METAL | MERCURY | MERCURY | BLASTX | 116 | 116 | 100 | 93,97 | 116 | AAA98222.1 | mercuric transport protein MerT |
| 17956_plasmid_novel_85786f65 | *Phytobacter diazotrophicus* | Pd-PT5 | 34 | merP | contig_4 | 11589 | 11858 | + | mercury resistance system peripl | plus | STRESS | METAL | MERCURY | MERCURY | BLASTX | 90 | 91 | 98,9 | 93,33 | 90 | AAA98223.1 | mercury resistance system periplasmic binding protein MerP |
| 17956_plasmid_novel_85786f65 | *Phytobacter diazotrophicus* | Pd-PT5 | 34 | merF | contig_4 | 11867 | 12109 | + | mercury resistance system transp | plus | STRESS | METAL | MERCURY | MERCURY | EXACTX | 81 | 81 | 100 | 100 | 81 | ABA25986.1 | mercury resistance system transport protein MerF |
| 17956_plasmid_novel_85786f65 | *Phytobacter diazotrophicus* | Pd-PT5 | 34 | merD | contig_4 | 13772 | 14134 | + | mercury resistance co-regulator M | plus | STRESS | METAL | MERCURY | MERCURY | BLASTX | 121 | 121 | 100 | 97,52 | 121 | AAC38221.1 | mercury resistance co-regulator MerD |
| 17956_plasmid_novel_85786f65 | *Phytobacter diazotrophicus* | Pd-PT5 | 34 | merE | contig_4 | 14134 | 14295 | + | broad-spectrum mercury transpor | plus | STRESS | METAL | MERCURY | MERCURY | PARTIALX | 54 | 78 | 69,23 | 100 | 54 | AAC38236.1 | broad-spectrum mercury transporter MerE |
| 17956_plasmid_2 | *Phytobacter diazotrophicus* | Pd-PT5 | 2 | ncrA | contig_3 | 45615 | 46910 | + | Metal Resistance | plus | STRESS | METAL | NICKEL | NICKEL | EXACTX | 432 | 432 | 100 | 100 | 432 | ABF61434.1 | Metal Resistance |
| 17956_plasmid_2 | *Phytobacter diazotrophicus* | Pd-PT5 | 2 | ncrB | contig_3 | 47019 | 47285 | + | nickel-sensing transcriptional rep | plus | STRESS | METAL | NICKEL | NICKEL | EXACTX | 89 | 89 | 100 | 100 | 89 | ABF61435.1 | nickel-sensing transcriptional repressor NcrB |
| 17956_plasmid_2 | *Phytobacter diazotrophicus* | Pd-PT5 | 2 | ncrC | contig_3 | 47301 | 48428 | + | Ni(II)/Co(II) efflux transporter perm | plus | STRESS | METAL | COPPER/NICKEL | COPPER/NICKEL | EXACTX | 376 | 376 | 100 | 100 | 376 | ADF64798.1 | Ni(II)/Co(II) efflux transporter permease subunit NcrC |
| 17956_plasmid_2 | *Phytobacter diazotrophicus* | Pd-PT5 | 2 | ncrY | contig_3 | 48593 | 49012 | + | nickel resistance OB fold protein | plus | STRESS | METAL | NICKEL | NICKEL | EXACTX | 140 | 140 | 100 | 100 | 140 | ABF61437.1 | nickel resistance OB fold protein NcrY |
| 17956_plasmid_2 | *Phytobacter diazotrophicus* | Pd-PT5 | 2 | silS | contig_3 | 77304 | 78758 | - | copper/silver sensor histidine kina | plus | STRESS | METAL | COPPER/SILVER | COPPER/SILVER | BLASTX | 485 | 491 | 98,78 | 98,14 | 485 | SPD-PT96882.1 | copper/silver sensor histidine kinase SilS |
| 17956_plasmid_2 | *Phytobacter diazotrophicus* | Pd-PT5 | 2 | silR | contig_3 | 78754 | 79431 | - | copper/silver response regulator | plus | STRESS | METAL | COPPER/SILVER | COPPER/SILVER | BLASTX | 226 | 226 | 100 | 97,79 | 226 | SPD-PT96883.1 | copper/silver response regulator transcription factor SilR |
| 17956_plasmid_2 | *Phytobacter diazotrophicus* | Pd-PT5 | 2 | silC | contig_3 | 79620 | 81002 | + | Cu(+)/Ag(+) efflux RND transport | plus | STRESS | METAL | COPPER/SILVER | COPPER/SILVER | BLASTX | 461 | 461 | 100 | 96,96 | 461 | SPD-PT96884.1 | Cu(+)/Ag(+) efflux RND transporter outer membrane channel SilC |
| 17956_plasmid_2 | *Phytobacter diazotrophicus* | Pd-PT5 | 2 | silF | contig_3 | 81035 | 81385 | + | Cu(+)/Ag(+) efflux RND transport | plus | STRESS | METAL | COPPER/SILVER | COPPER/SILVER | BLASTX | 117 | 117 | 100 | 96,58 | 117 | KGL71342.1 | Cu(+)/Ag(+) efflux RND transporter periplasmic metallochaperone |
| 17956_plasmid_2 | *Phytobacter diazotrophicus* | Pd-PT5 | 2 | silB | contig_3 | 81502 | 82791 | + | Cu(+)/Ag(+) efflux RND transport | plus | STRESS | METAL | COPPER/SILVER | COPPER/SILVER | BLASTX | 430 | 430 | 100 | 96,05 | 430 | AAD11748.1 | Cu(+)/Ag(+) efflux RND transporter periplasmic adaptor subunit Si |
| 17956_plasmid_2 | *Phytobacter diazotrophicus* | Pd-PT5 | 2 | silA | contig_3 | 82805 | 85948 | + | Cu(+)/Ag(+) efflux RND transport | plus | STRESS | METAL | COPPER/SILVER | COPPER/SILVER | BLASTX | 1048 | 1048 | 100 | 99,24 | 1048 | AAD11749.1 | Cu(+)/Ag(+) efflux RND transporter permease subunit SilA |
| 17956_plasmid_2 | *Phytobacter diazotrophicus* | Pd-PT5 | 2 | silP | contig_3 | 86576 | 89044 | + | Ag(+)-translocating P-type ATPas | plus | STRESS | METAL | SILVER | SILVER | BLASTX | 823 | 824 | 100 | 98,42 | 824 | AAD11750.1 | Ag(+)-translocating P-type ATPase SilP |
| 17956_plasmid_2 | *Phytobacter diazotrophicus* | Pd-PT5 | 2 | pcoA | contig_3 | 91029 | 92843 | + | multicopper oxidase PcoA | plus | STRESS | METAL | COPPER | COPPER | EXACTX | 605 | 605 | 100 | 100 | 605 | CAA58525.1 | multicopper oxidase PcoA |
| 17956_plasmid_2 | *Phytobacter diazotrophicus* | Pd-PT5 | 2 | pcoB | contig_3 | 92852 | 93739 | + | copper-binding protein PcoB | plus | STRESS | METAL | COPPER | COPPER | BLASTX | 296 | 296 | 100 | 99,66 | 296 | CAA58526.1 | copper-binding protein PcoB |
| 17956_plasmid_2 | *Phytobacter diazotrophicus* | Pd-PT5 | 2 | pcoC | contig_3 | 93782 | 94159 | + | copper resistance system metallo | plus | STRESS | METAL | COPPER | COPPER | EXACTX | 126 | 126 | 100 | 100 | 126 | CAA58527.1 | copper resistance system metallochaperone PcoC |
| 17956_plasmid_2 | *Phytobacter diazotrophicus* | Pd-PT5 | 2 | pcoD | contig_3 | 94167 | 95093 | + | copper resistance inner membran | plus | STRESS | METAL | COPPER | COPPER | BLASTX | 309 | 309 | 100 | 99,35 | 309 | CAA58528.1 | copper resistance inner membrane protein PcoD |
| 17956_plasmid_2 | *Phytobacter diazotrophicus* | Pd-PT5 | 2 | pcoR | contig_3 | 95151 | 95828 | + | copper response regulator transc | plus | STRESS | METAL | COPPER | COPPER | EXACTX | 226 | 226 | 100 | 100 | 226 | CAA58529.1 | copper response regulator transcription factor PcoR |
| 17956_plasmid_2 | *Phytobacter diazotrophicus* | Pd-PT5 | 2 | pcoS | contig_3 | 95828 | 97225 | + | copper resistance membrane spa | plus | STRESS | METAL | COPPER | COPPER | BLASTX | 466 | 466 | 100 | 98,71 | 466 | CAA58530.1 | copper resistance membrane spanning protein PcoS |
| 1818.2_chromosome | *Phytobacter ursingii* | Pu-PT4i | | fieF | contig_1 | 609752 | 610624 | + | CDF family cation-efflux transpor | plus | STRESS | METAL | NA | NA | BLASTX | 291 | 300 | 97 | 87,97 | 291 | BAB89353.1 | CDF family cation-efflux transporter FieF |
| 1818.2_chromosome | *Phytobacter ursingii* | Pu-PT4i | | aph(3')-Ia | contig_1 | 1889297 | 1890109 | + | aminoglycoside O-phosphotransf | core | AMR | AMR | AMINOGLYCOSIDE | KANAMYCIN | EXACTX | 271 | 271 | 100 | 100 | 271 | WP_012695470. | aminoglycoside O-phosphotransferase APH(3')-Ia |
| 1818.2_chromosome | *Phytobacter ursingii* | Pu-PT4i | | clpK | contig_1 | 1897829 | 1900615 | - | heat shock survival AAA family AT | plus | STRESS | HEAT | NA | NA | BLASTX | 929 | 949 | 97,89 | 99,25 | 929 | ASF80763.1 | heat shock survival AAA family ATPase ClpK |
| 1818.2_chromosome | *Phytobacter ursingii* | Pu-PT4i | | hsp20 | contig_1 | 1900724 | 1901290 | - | small heat shock protein sHSP20 | plus | STRESS | HEAT | NA | NA | EXACTX | 189 | 189 | 100 | 100 | 189 | CDY80020.1 | small heat shock protein sHSP20 |
| 1818.2_chromosome | *Phytobacter ursingii* | Pu-PT4i | | arsR | contig_1 | 3066102 | 3066452 | + | As(III)-sensing metalloregulatory | plus | STRESS | METAL | ARSENIC | ARSENIC | EXACTX | 117 | 117 | 100 | 100 | 117 | AAB09624.1 | As(III)-sensing metalloregulatory transcriptional repressor ArsR |

| | | | | | | | | | | | | | | | | | | | | | | |
|---|---|---|---|---|---|---|---|---|---|---|---|---|---|---|---|---|---|---|---|---|---|---|
| 1818.2_chromosome | *Phytobacter ursingii* | Pu-PT4i | | arsD | contig_1 | 3066503 | 3066862 | + | arsenite efflux transporter metall | plus | STRESS | METAL | ARSENIC | ARSENITE | BLASTX | 120 | 120 | 100 | 98,33 | 120 | AAB09625.1 | arsenite efflux transporter metallochaperone ArsD |
| 1818.2_chromosome | *Phytobacter ursingii* | Pu-PT4i | | arsA | contig_1 | 3066883 | 3068631 | + | arsenite efflux transporter ATPas | plus | STRESS | METAL | ARSENIC | ARSENITE | BLASTX | 583 | 583 | 100 | 99,14 | 583 | AAB09626.1 | arsenite efflux transporter ATPase subunit ArsA |
| 1818.2_chromosome | *Phytobacter ursingii* | Pu-PT4i | | arsB | contig_1 | 3068683 | 3069969 | + | arsenite efflux transporter membr | plus | STRESS | METAL | ARSENIC | ARSENITE | BLASTX | 429 | 429 | 100 | 98,37 | 429 | BAA24823.1 | arsenite efflux transporter membrane subunit ArsB |
| 1818.2_chromosome | *Phytobacter ursingii* | Pu-PT4i | | arsC | contig_1 | 3069985 | 3070407 | + | glutaredoxin-dependent arsenate | plus | STRESS | METAL | ARSENIC | ARSENATE | BLASTX | 141 | 141 | 100 | 99,29 | 141 | AAB09628.1 | glutaredoxin-dependent arsenate reductase |
| 1818.2_chromosome | *Phytobacter ursingii* | Pu-PT4i | | aph(3')-Ia | contig_1 | 3371298 | 3372110 | - | aminoglycoside O-phosphotransf | core | AMR | AMR | AMINOGLYCOSIDE | KANAMYCIN | EXACTX | 271 | 271 | 100 | 100 | 271 | WP_012695470. | aminoglycoside O-phosphotransferase APH(3')-Ia |
| 1818.2_chromosome | *Phytobacter ursingii* | Pu-PT4i | | arsC | contig_1 | 3464551 | 3464973 | - | glutaredoxin-dependent arsenate | plus | STRESS | METAL | ARSENIC | ARSENATE | BLASTX | 141 | 141 | 100 | 98,58 | 141 | AAB09628.1 | glutaredoxin-dependent arsenate reductase |
| 1818.2_chromosome | *Phytobacter ursingii* | Pu-PT4i | | arsB | contig_1 | 3464989 | 3466275 | - | arsenite efflux transporter membr | plus | STRESS | METAL | ARSENIC | ARSENITE | BLASTX | 429 | 429 | 100 | 98,37 | 429 | BAA24823.1 | arsenite efflux transporter membrane subunit ArsB |
| 1818.2_chromosome | *Phytobacter ursingii* | Pu-PT4i | | arsA | contig_1 | 3466327 | 3468075 | - | arsenite efflux transporter ATPas | plus | STRESS | METAL | ARSENIC | ARSENITE | BLASTX | 583 | 583 | 100 | 99,14 | 583 | AAB09626.1 | arsenite efflux transporter ATPase subunit ArsA |
| 1818.2_chromosome | *Phytobacter ursingii* | Pu-PT4i | | arsD | contig_1 | 3468096 | 3468455 | - | arsenite efflux transporter metall | plus | STRESS | METAL | ARSENIC | ARSENITE | BLASTX | 120 | 120 | 100 | 98,33 | 120 | AAB09625.1 | arsenite efflux transporter metallochaperone ArsD |
| 1818.2_chromosome | *Phytobacter ursingii* | Pu-PT4i | | arsR | contig_1 | 3468506 | 3468856 | - | As(III)-sensing metalloregulatory | plus | STRESS | METAL | ARSENIC | ARSENIC | EXACTX | 117 | 117 | 100 | 100 | 117 | AAB09624.1 | As(III)-sensing metalloregulatory transcriptional repressor ArsR |
| 1818.2_chromosome | *Phytobacter ursingii* | Pu-PT4i | | aph(3')-Ia | contig_1 | 3964938 | 3965750 | + | aminoglycoside O-phosphotransf | core | AMR | AMR | AMINOGLYCOSIDE | KANAMYCIN | EXACTX | 271 | 271 | 100 | 100 | 271 | WP_012695470. | aminoglycoside O-phosphotransferase APH(3')-Ia |
| 1818.2_plasmid_1 | *Phytobacter ursingii* | Pu-PT4i | 35 | silS | contig_2 | 30378 | 31832 | - | copper/silver sensor histidine kin | plus | STRESS | METAL | COPPER/SILVER | COPPER/SILVER | BLASTX | 485 | 491 | 98,78 | 98,14 | 485 | SPD-PT96882.1 | copper/silver sensor histidine kinase SilS |
| 1818.2_plasmid_1 | *Phytobacter ursingii* | Pu-PT4i | 35 | silR | contig_2 | 31828 | 32505 | - | copper/silver response regulator | plus | STRESS | METAL | COPPER/SILVER | COPPER/SILVER | BLASTX | 226 | 226 | 100 | 97,79 | 226 | SPD-PT96883.1 | copper/silver response regulator transcription factor SilR |
| 1818.2_plasmid_1 | *Phytobacter ursingii* | Pu-PT4i | 35 | silC | contig_2 | 32694 | 34076 | + | Cu(+)/Ag(+) efflux RND transport | plus | STRESS | METAL | COPPER/SILVER | COPPER/SILVER | BLASTX | 461 | 461 | 100 | 96,96 | 461 | SPD-PT96884.1 | Cu(+)/Ag(+) efflux RND transporter outer membrane channel SilC |
| 1818.2_plasmid_1 | *Phytobacter ursingii* | Pu-PT4i | 35 | silF | contig_2 | 34109 | 34459 | + | Cu(+)/Ag(+) efflux RND transport | plus | STRESS | METAL | COPPER/SILVER | COPPER/SILVER | BLASTX | 117 | 117 | 100 | 96,58 | 117 | KGL71342.1 | Cu(+)/Ag(+) efflux RND transporter periplasmic metallochaperone |
| 1818.2_plasmid_1 | *Phytobacter ursingii* | Pu-PT4i | 35 | silB | contig_2 | 34576 | 35865 | + | Cu(+)/Ag(+) efflux RND transport | plus | STRESS | METAL | COPPER/SILVER | COPPER/SILVER | BLASTX | 430 | 430 | 100 | 96,05 | 430 | AAD11748.1 | Cu(+)/Ag(+) efflux RND transporter periplasmic adaptor subunit Si |
| 1818.2_plasmid_1 | *Phytobacter ursingii* | Pu-PT4i | 35 | silA | contig_2 | 35879 | 39022 | + | Cu(+)/Ag(+) efflux RND transport | plus | STRESS | METAL | COPPER/SILVER | COPPER/SILVER | BLASTX | 1048 | 1048 | 100 | 99,05 | 1048 | AAD11749.1 | Cu(+)/Ag(+) efflux RND transporter permease subunit SilA |
| 1818.2_plasmid_1 | *Phytobacter ursingii* | Pu-PT4i | 35 | silP | contig_2 | 39650 | 42118 | + | Ag(+)-translocating P-type ATPas | plus | STRESS | METAL | SILVER | SILVER | BLASTX | 823 | 824 | 100 | 98,54 | 824 | AAD11750.1 | Ag(+)-translocating P-type ATPase SilP |
| 1818.2_plasmid_1 | *Phytobacter ursingii* | Pu-PT4i | 35 | pcoA | contig_2 | 44103 | 45917 | + | multicopper oxidase PcoA | plus | STRESS | METAL | COPPER | COPPER | EXACTX | 605 | 605 | 100 | 100 | 605 | CAA58525.1 | multicopper oxidase PcoA |
| 1818.2_plasmid_1 | *Phytobacter ursingii* | Pu-PT4i | 35 | pcoB | contig_2 | 45926 | 46813 | + | copper-binding protein PcoB | plus | STRESS | METAL | COPPER | COPPER | BLASTX | 296 | 296 | 100 | 99,66 | 296 | CAA58526.1 | copper-binding protein PcoB |
| 1818.2_plasmid_1 | *Phytobacter ursingii* | Pu-PT4i | 35 | pcoC | contig_2 | 46856 | 47233 | + | copper resistance system metall | plus | STRESS | METAL | COPPER | COPPER | EXACTX | 126 | 126 | 100 | 100 | 126 | CAA58527.1 | copper resistance system metallochaperone PcoC |
| 1818.2_plasmid_1 | *Phytobacter ursingii* | Pu-PT4i | 35 | pcoD | contig_2 | 47241 | 48167 | + | copper resistance inner membra | plus | STRESS | METAL | COPPER | COPPER | EXACTX | 309 | 309 | 100 | 100 | 309 | CAA58528.1 | copper resistance inner membrane protein PcoD |
| 1818.2_plasmid_1 | *Phytobacter ursingii* | Pu-PT4i | 35 | pcoR | contig_2 | 48225 | 48902 | + | copper response regulator transc | plus | STRESS | METAL | COPPER | COPPER | EXACTX | 226 | 226 | 100 | 100 | 226 | CAA58529.1 | copper response regulator transcription factor PcoR |
| 1818.2_plasmid_1 | *Phytobacter ursingii* | Pu-PT4i | 35 | pcoS | contig_2 | 48902 | 50299 | + | copper resistance membrane spa | plus | STRESS | METAL | COPPER | COPPER | BLASTX | 466 | 466 | 100 | 98,71 | 466 | CAA58530.1 | copper resistance membrane spanning protein PcoS |
| 1818.2_plasmid_1 | *Phytobacter ursingii* | Pu-PT4i | 35 | aph(3')-Ia | contig_2 | 54911 | 55723 | + | aminoglycoside O-phosphotransf | core | AMR | AMR | AMINOGLYCOSIDE | KANAMYCIN | EXACTX | 271 | 271 | 100 | 100 | 271 | WP_012695470. | aminoglycoside O-phosphotransferase APH(3')-Ia |
| 1818.2_plasmid_1 | *Phytobacter ursingii* | Pu-PT4i | 35 | arsC | contig_2 | 63874 | 64293 | + | glutaredoxin-dependent arsenate | plus | STRESS | METAL | ARSENIC | ARSENATE | BLASTX | 140 | 141 | 99,29 | 90 | 140 | AAA21096.1 | glutaredoxin-dependent arsenate reductase |
| 1818.2_plasmid_1 | *Phytobacter ursingii* | Pu-PT4i | 35 | merE | contig_2 | 115587 | 115820 | - | broad-spectrum mercury transpo | plus | STRESS | METAL | MERCURY | MERCURY | BLASTX | 78 | 78 | 100 | 96,15 | 78 | AAC38236.1 | broad-spectrum mercury transporter MerE |
| 1818.2_plasmid_1 | *Phytobacter ursingii* | Pu-PT4i | 35 | merD | contig_2 | 115820 | 116182 | - | mercury resistance co-regulator | plus | STRESS | METAL | MERCURY | MERCURY | BLASTX | 121 | 121 | 100 | 90,08 | 121 | AAC38221.1 | mercury resistance co-regulator MerD |
| 1818.2_plasmid_1 | *Phytobacter ursingii* | Pu-PT4i | 35 | merA | contig_2 | 116203 | 117885 | - | mercury(II) reductase | plus | STRESS | METAL | MERCURY | MERCURY | BLASTX | 561 | 561 | 100 | 93,23 | 561 | ACU65296.1 | mercury(II) reductase |
| 1818.2_plasmid_1 | *Phytobacter ursingii* | Pu-PT4i | 35 | merT | contig_2 | 118671 | 119015 | - | mercuric transport protein MerT | plus | STRESS | METAL | MERCURY | MERCURY | BLASTX | 115 | 116 | 99,14 | 99,13 | 115 | CAA70196.1 | mercuric transport protein MerT |
| 1818.2_plasmid_1 | *Phytobacter ursingii* | Pu-PT4i | 35 | merR | contig_2 | 119105 | 119530 | + | mercury resistance transcriptiona | plus | STRESS | METAL | MERCURY | MERCURY | BLASTX | 142 | 144 | 98,61 | 92,96 | 142 | CAA77320.1 | mercury resistance transcriptional regulator MerR |
| 1818.2_plasmid_1 | *Phytobacter ursingii* | Pu-PT4i | 35 | sul1 | contig_2 | 130556 | 131392 | - | sulfonamide-resistant dihydropte | core | AMR | AMR | SULFONAMIDE | SULFONAMIDE | EXACTX | 279 | 279 | 100 | 100 | 279 | WP_000259031. | sulfonamide-resistant dihydropteroate synthase Sul1 |
| 1818.2_plasmid_1 | *Phytobacter ursingii* | Pu-PT4i | 35 | qacE | contig_2 | 131389 | 131673 | - | quaternary ammonium compoun | core | STRESS | BIOCIDE | QUATERNARY AMM | QUATERNARY AMM | PARTIALX | 95 | 115 | 82,61 | 95,79 | 95 | WP_000679427. | quaternary ammonium compound efflux SMR transporter QacE de |
| 1818.2_plasmid_1 | *Phytobacter ursingii* | Pu-PT4i | 35 | qnrA1 | contig_2 | 133047 | 133700 | - | quinolone resistance pentapeptid | core | AMR | AMR | QUINOLONE | QUINOLONE | ALLELEX | 218 | 218 | 100 | 100 | 218 | WP_012579084. | quinolone resistance pentapeptide repeat protein QnrA1 |
| 1818.2_plasmid_1 | *Phytobacter ursingii* | Pu-PT4i | 35 | sul1 | contig_2 | 135918 | 136754 | - | sulfonamide-resistant dihydropte | core | AMR | AMR | SULFONAMIDE | SULFONAMIDE | EXACTX | 279 | 279 | 100 | 100 | 279 | WP_000259031. | sulfonamide-resistant dihydropteroate synthase Sul1 |
| 1818.2_plasmid_1 | *Phytobacter ursingii* | Pu-PT4i | 35 | qacEdelta1 | contig_2 | 136751 | 137095 | - | quaternary ammonium compoun | core | STRESS | BIOCIDE | QUATERNARY AMM | QUATERNARY AMM | ALLELEX | 115 | 115 | 100 | 100 | 115 | WP_000679427. | quaternary ammonium compound efflux SMR transporter QacE de |
| 1818.2_plasmid_1 | *Phytobacter ursingii* | Pu-PT4i | 35 | aadA2 | contig_2 | 137262 | 138050 | - | ANT(3'')-Ia family aminoglycoside | core | AMR | AMR | AMINOGLYCOSIDE | STREPTOMYCIN | EXACTX | 263 | 263 | 100 | 100 | 263 | WP_001261740. | ANT(3'')-Ia family aminoglycoside nucleotidyltransferase AadA2 |
| 1818.2_plasmid_1 | *Phytobacter ursingii* | Pu-PT4i | 35 | ant(2'')-Ia | contig_2 | 138111 | 138641 | - | aminoglycoside nucleotidyltransf | core | AMR | AMR | AMINOGLYCOSIDE | GENTAMICIN/KANA | EXACTX | 177 | 177 | 100 | 100 | 177 | WP_000381802. | aminoglycoside nucleotidyltransferase ANT(2'')-Ia |
| 1818.2_plasmid_1 | *Phytobacter ursingii* | Pu-PT4i | 35 | merE | contig_2 | 177304 | 177537 | - | broad-spectrum mercury transpo | plus | STRESS | METAL | MERCURY | MERCURY | BLASTX | 78 | 78 | 100 | 96,15 | 78 | AAC38236.1 | broad-spectrum mercury transporter MerE |
| 1818.2_plasmid_1 | *Phytobacter ursingii* | Pu-PT4i | 35 | merD | contig_2 | 177537 | 177899 | - | mercury resistance co-regulator | plus | STRESS | METAL | MERCURY | MERCURY | BLASTX | 121 | 121 | 100 | 90,08 | 121 | AAC38221.1 | mercury resistance co-regulator MerD |
| 1818.2_plasmid_1 | *Phytobacter ursingii* | Pu-PT4i | 35 | merA | contig_2 | 177920 | 179602 | - | mercury(II) reductase | plus | STRESS | METAL | MERCURY | MERCURY | BLASTX | 561 | 561 | 100 | 93,23 | 561 | ACU65296.1 | mercury(II) reductase |
| 1818.2_plasmid_1 | *Phytobacter ursingii* | Pu-PT4i | 35 | merT | contig_2 | 180388 | 180732 | - | mercuric transport protein MerT | plus | STRESS | METAL | MERCURY | MERCURY | BLASTX | 115 | 116 | 99,14 | 99,13 | 115 | CAA70196.1 | mercuric transport protein MerT |
| 1818.2_plasmid_1 | *Phytobacter ursingii* | Pu-PT4i | 35 | merR | contig_2 | 180837 | 181262 | + | mercury resistance transcriptiona | plus | STRESS | METAL | MERCURY | MERCURY | BLASTX | 142 | 144 | 98,61 | 92,96 | 142 | CAA77320.1 | mercury resistance transcriptional regulator MerR |
| 18280_chromosome | *Phytobacter diazotrophicus* | PD-PT2 | | fieF | contig_1 | 331221 | 332096 | - | CDF family cation-efflux transpor | plus | STRESS | METAL | NA | NA | BLASTX | 292 | 300 | 97,33 | 88,36 | 292 | BAE77395.1 | CDF family cation-efflux transporter FieF |
| 18280_chromosome | *Phytobacter diazotrophicus* | PD-PT2 | | oqxA | contig_10 | 162168 | 163340 | + | multidrug efflux RND transporter | core | AMR | AMR | PHENICOL/QUINOL | PHENICOL/QUINOL | BLASTX | 391 | 391 | 100 | 90,54 | 391 | WP_002914189. | multidrug efflux RND transporter periplasmic adaptor subunit Oqx |
| 18280_chromosome | *Phytobacter diazotrophicus* | PD-PT2 | | oqxB | contig_10 | 163367 | 166516 | + | multidrug efflux RND transporter | core | AMR | AMR | PHENICOL/QUINOL | PHENICOL/QUINOL | BLASTX | 1050 | 1050 | 100 | 97,05 | 1050 | WP_004174783. | multidrug efflux RND transporter permease subunit OqxB5 |
| 18280_chromosome | *Phytobacter diazotrophicus* | PD-PT2 | | silE | contig_15 | 18770 | 19198 | - | silver-binding protein SilE | plus | STRESS | METAL | SILVER | SILVER | BLASTX | 143 | 143 | 100 | 92,31 | 143 | AAD11743.1 | silver-binding protein SilE |
| 18280_chromosome | *Phytobacter diazotrophicus* | PD-PT2 | | silS | contig_15 | 19452 | 20924 | - | copper/silver sensor histidine kin | plus | STRESS | METAL | COPPER/SILVER | COPPER/SILVER | BLASTX | 491 | 491 | 100 | 99,19 | 491 | SPD-PT96882.1 | copper/silver sensor histidine kinase SilS |
| 18280_chromosome | *Phytobacter diazotrophicus* | PD-PT2 | | silR | contig_15 | 20920 | 21597 | - | copper/silver response regulator | plus | STRESS | METAL | COPPER/SILVER | COPPER/SILVER | EXACTX | 226 | 226 | 100 | 100 | 226 | SPD-PT96883.1 | copper/silver response regulator transcription factor SilR |
| 18280_chromosome | *Phytobacter diazotrophicus* | PD-PT2 | | silC | contig_15 | 21787 | 23169 | + | Cu(+)/Ag(+) efflux RND transport | plus | STRESS | METAL | COPPER/SILVER | COPPER/SILVER | EXACTX | 461 | 461 | 100 | 100 | 461 | SPD-PT96884.1 | Cu(+)/Ag(+) efflux RND transporter outer membrane channel SilC |
| 18280_chromosome | *Phytobacter diazotrophicus* | PD-PT2 | | silF | contig_15 | 23201 | 23551 | + | Cu(+)/Ag(+) efflux RND transport | plus | STRESS | METAL | COPPER/SILVER | COPPER/SILVER | BLASTX | 117 | 117 | 100 | 98,29 | 117 | KGL71342.1 | Cu(+)/Ag(+) efflux RND transporter periplasmic metallochaperone |
| 18280_chromosome | *Phytobacter diazotrophicus* | PD-PT2 | | silB | contig_15 | 23668 | 24957 | + | Cu(+)/Ag(+) efflux RND transport | plus | STRESS | METAL | COPPER/SILVER | COPPER/SILVER | BLASTX | 430 | 430 | 100 | 96,98 | 430 | AAD11748.1 | Cu(+)/Ag(+) efflux RND transporter periplasmic adaptor subunit Si |
| 18280_chromosome | *Phytobacter diazotrophicus* | PD-PT2 | | silA | contig_15 | 24971 | 28114 | + | Cu(+)/Ag(+) efflux RND transport | plus | STRESS | METAL | COPPER/SILVER | COPPER/SILVER | BLASTX | 1048 | 1048 | 100 | 99,24 | 1048 | AAD11749.1 | Cu(+)/Ag(+) efflux RND transporter permease subunit SilA |
| 18280_chromosome | *Phytobacter diazotrophicus* | PD-PT2 | | silP | contig_15 | 28742 | 31216 | + | Ag(+)-translocating P-type ATPas | plus | STRESS | METAL | SILVER | SILVER | BLASTX | 825 | 824 | 100 | 96,37 | 826 | AAD11750.1 | Ag(+)-translocating P-type ATPase SilP |
| 18280_chromosome | *Phytobacter diazotrophicus* | PD-PT2 | | pcoA | contig_15 | 33201 | 35015 | + | multicopper oxidase PcoA | plus | STRESS | METAL | COPPER | COPPER | EXACTX | 605 | 605 | 100 | 100 | 605 | CAA58525.1 | multicopper oxidase PcoA |
| 18280_chromosome | *Phytobacter diazotrophicus* | PD-PT2 | | pcoB | contig_15 | 35024 | 35911 | + | copper-binding protein PcoB | plus | STRESS | METAL | COPPER | COPPER | BLASTX | 296 | 296 | 100 | 99,66 | 296 | CAA58526.1 | copper-binding protein PcoB |
| 18280_chromosome | *Phytobacter diazotrophicus* | PD-PT2 | | pcoC | contig_15 | 35954 | 36331 | + | copper resistance system metall | plus | STRESS | METAL | COPPER | COPPER | EXACTX | 126 | 126 | 100 | 100 | 126 | CAA58527.1 | copper resistance system metallochaperone PcoC |
| 18280_chromosome | *Phytobacter diazotrophicus* | PD-PT2 | | pcoD | contig_15 | 36339 | 37265 | + | copper resistance inner membra | plus | STRESS | METAL | COPPER | COPPER | EXACTX | 309 | 309 | 100 | 100 | 309 | CAA58528.1 | copper resistance inner membrane protein PcoD |
| 18280_chromosome | *Phytobacter diazotrophicus* | PD-PT2 | | pcoR | contig_15 | 37323 | 38000 | + | copper response regulator transc | plus | STRESS | METAL | COPPER | COPPER | EXACTX | 226 | 226 | 100 | 100 | 226 | CAA58529.1 | copper response regulator transcription factor PcoR |
| 18280_chromosome | *Phytobacter diazotrophicus* | PD-PT2 | | pcoS | contig_15 | 38000 | 39397 | + | copper resistance membrane spa | plus | STRESS | METAL | COPPER | COPPER | BLASTX | 466 | 466 | 100 | 98,71 | 466 | CAA58530.1 | copper resistance membrane spanning protein PcoS |
| 18280_chromosome | *Phytobacter diazotrophicus* | PD-PT2 | | arsC | contig_2 | 455340 | 455762 | + | glutaredoxin-dependent arsenate | plus | STRESS | METAL | ARSENIC | ARSENATE | BLASTX | 141 | 141 | 100 | 92,2 | 141 | BAA24824.1 | glutaredoxin-dependent arsenate reductase |
| 18280_chromosome | *Phytobacter diazotrophicus* | PD-PT2 | | ncrY | contig_2 | 739774 | 740193 | - | nickel resistance OB fold protein | plus | STRESS | METAL | NICKEL | NICKEL | EXACTX | 140 | 140 | 100 | 100 | 140 | ABF61437.1 | nickel resistance OB fold protein NcrY |
| 18280_chromosome | *Phytobacter diazotrophicus* | PD-PT2 | | ncrC | contig_2 | 740358 | 741485 | - | Ni(II)/Co(II) efflux transporter per | plus | STRESS | METAL | COPPER/NICKEL | COPPER/NICKEL | EXACTX | 376 | 376 | 100 | 100 | 376 | ADF64798.1 | Ni(II)/Co(II) efflux transporter permease subunit NcrC |
| 18280_chromosome | *Phytobacter diazotrophicus* | PD-PT2 | | ncrB | contig_2 | 741501 | 741767 | - | nickel-sensing transcriptional rep | plus | STRESS | METAL | NICKEL | NICKEL | EXACTX | 89 | 89 | 100 | 100 | 89 | ABF61435.1 | nickel-sensing transcriptional repressor NcrB |
| 18280_chromosome | *Phytobacter diazotrophicus* | PD-PT2 | | ncrA | contig_2 | 741876 | 743171 | - | Metal Resistance | plus | STRESS | METAL | NICKEL | NICKEL | EXACTX | 432 | 432 | 100 | 100 | 432 | ABF61434.1 | Metal Resistance |
| 18618_chromosome | *Phytobacter diazotrophicus* | Pd-PT7 | | arsC | contig_1 | 2486841 | 2487263 | + | glutaredoxin-dependent arsenate | plus | STRESS | METAL | ARSENIC | ARSENATE | BLASTX | 141 | 141 | 100 | 92,2 | 141 | BAA24824.1 | glutaredoxin-dependent arsenate reductase |
| 18618_chromosome | *Phytobacter diazotrophicus* | Pd-PT7 | | oqxA | contig_1 | 3268248 | 3269420 | + | multidrug efflux RND transporter | core | AMR | AMR | PHENICOL/QUINOL | PHENICOL/QUINOL | BLASTX | 391 | 391 | 100 | 90,54 | 391 | WP_002914189. | multidrug efflux RND transporter periplasmic adaptor subunit Oqx |
| 18618_chromosome | *Phytobacter diazotrophicus* | Pd-PT7 | | oqxB | contig_1 | 3269447 | 3272596 | + | multidrug efflux RND transporter | core | AMR | AMR | PHENICOL/QUINOL | PHENICOL/QUINOL | BLASTX | 1050 | 1050 | 100 | 97,05 | 1050 | WP_004174783. | multidrug efflux RND transporter permease subunit OqxB5 |
| 18618_chromosome | *Phytobacter diazotrophicus* | Pd-PT7 | | fieF | contig_1 | 5474159 | 5475034 | - | CDF family cation-efflux transpor | plus | STRESS | METAL | NA | NA | BLASTX | 292 | 300 | 97,33 | 88,36 | 292 | BAE77395.1 | CDF family cation-efflux transporter FieF |
| 18618_plasmid_AA831_1 | *Phytobacter diazotrophicus* | Pd-PT7 | 2 | pcoS | contig_2 | 40657 | 42054 | - | copper resistance membrane spa | plus | STRESS | METAL | COPPER | COPPER | BLASTX | 466 | 466 | 100 | 98,71 | 466 | CAA58530.1 | copper resistance membrane spanning protein PcoS |
| 18618_plasmid_AA831_1 | *Phytobacter diazotrophicus* | Pd-PT7 | 2 | pcoR | contig_2 | 42054 | 42731 | - | copper response regulator transc | plus | STRESS | METAL | COPPER | COPPER | EXACTX | 226 | 226 | 100 | 100 | 226 | CAA58529.1 | copper response regulator transcription factor PcoR |
| 18618_plasmid_AA831_1 | *Phytobacter diazotrophicus* | Pd-PT7 | 2 | pcoD | contig_2 | 42789 | 43715 | - | copper resistance inner membra | plus | STRESS | METAL | COPPER | COPPER | EXACTX | 309 | 309 | 100 | 100 | 309 | CAA58528.1 | copper resistance inner membrane protein PcoD |
| 18618_plasmid_AA831_1 | *Phytobacter diazotrophicus* | Pd-PT7 | 2 | pcoC | contig_2 | 43723 | 44100 | - | copper resistance system metall | plus | STRESS | METAL | COPPER | COPPER | EXACTX | 126 | 126 | 100 | 100 | 126 | CAA58527.1 | copper resistance system metallochaperone PcoC |
| 18618_plasmid_AA831_1 | *Phytobacter diazotrophicus* | Pd-PT7 | 2 | pcoB | contig_2 | 44143 | 45030 | - | copper-binding protein PcoB | plus | STRESS | METAL | COPPER | COPPER | BLASTX | 296 | 296 | 100 | 99,66 | 296 | CAA58526.1 | copper-binding protein PcoB |
| 18618_plasmid_AA831_1 | *Phytobacter diazotrophicus* | Pd-PT7 | 2 | pcoA | contig_2 | 45039 | 46853 | - | multicopper oxidase PcoA | plus | STRESS | METAL | COPPER | COPPER | EXACTX | 605 | 605 | 100 | 100 | 605 | CAA58525.1 | multicopper oxidase PcoA |
| 18618_plasmid_AA831_1 | *Phytobacter diazotrophicus* | Pd-PT7 | 2 | silP | contig_2 | 48838 | 51306 | - | Ag(+)-translocating P-type ATPas | plus | STRESS | METAL | SILVER | SILVER | BLASTX | 823 | 824 | 100 | 97,21 | 824 | AAD11750.1 | Ag(+)-translocating P-type ATPase SilP |
| 18618_plasmid_AA831_1 | *Phytobacter diazotrophicus* | Pd-PT7 | 2 | silA | contig_2 | 51934 | 55077 | - | Cu(+)/Ag(+) efflux RND transport | plus | STRESS | METAL | COPPER/SILVER | COPPER/SILVER | BLASTX | 1048 | 1048 | 100 | 98,57 | 1048 | AAD11749.1 | Cu(+)/Ag(+) efflux RND transporter permease subunit SilA |
| 18618_plasmid_AA831_1 | *Phytobacter diazotrophicus* | Pd-PT7 | 2 | silB | contig_2 | 55091 | 56380 | - | Cu(+)/Ag(+) efflux RND transport | plus | STRESS | METAL | COPPER/SILVER | COPPER/SILVER | BLASTX | 430 | 430 | 100 | 97,44 | 430 | AAD11748.1 | Cu(+)/Ag(+) efflux RND transporter periplasmic adaptor subunit Si |
| 18618_plasmid_AA831_1 | *Phytobacter diazotrophicus* | Pd-PT7 | 2 | silF | contig_2 | 56497 | 56847 | - | Cu(+)/Ag(+) efflux RND transport | plus | STRESS | METAL | COPPER/SILVER | COPPER/SILVER | BLASTX | 117 | 117 | 100 | 96,58 | 117 | KGL71342.1 | Cu(+)/Ag(+) efflux RND transporter periplasmic metallochaperone |
| 18618_plasmid_AA831_1 | *Phytobacter diazotrophicus* | Pd-PT7 | 2 | silC | contig_2 | 56879 | 58261 | - | Cu(+)/Ag(+) efflux RND transport | plus | STRESS | METAL | COPPER/SILVER | COPPER/SILVER | BLASTX | 461 | 461 | 100 | 97,4 | 461 | SPD-PT96884.1 | Cu(+)/Ag(+) efflux RND transporter outer membrane channel SilC |
| 18618_plasmid_AA831_1 | *Phytobacter diazotrophicus* | Pd-PT7 | 2 | silR | contig_2 | 58451 | 59128 | + | copper/silver response regulator | plus | STRESS | METAL | COPPER/SILVER | COPPER/SILVER | BLASTX | 226 | 226 | 100 | 97,35 | 226 | SPD-PT96883.1 | copper/silver response regulator transcription factor SilR |
| 18618_plasmid_AA831_1 | *Phytobacter diazotrophicus* | Pd-PT7 | 2 | silS | contig_2 | 59124 | 60596 | + | copper/silver sensor histidine kin | plus | STRESS | METAL | COPPER/SILVER | COPPER/SILVER | BLASTX | 491 | 491 | 100 | 95,32 | 491 | SPD-PT96882.1 | copper/silver sensor histidine kinase SilS |
| 18618_plasmid_AA831_1 | *Phytobacter diazotrophicus* | Pd-PT7 | 2 | ncrY | contig_2 | 88872 | 89291 | - | nickel resistance OB fold protein | plus | STRESS | METAL | NICKEL | NICKEL | EXACTX | 140 | 140 | 100 | 100 | 140 | ABF61437.1 | nickel resistance OB fold protein NcrY |
| 18618_plasmid_AA831_1 | *Phytobacter diazotrophicus* | Pd-PT7 | 2 | ncrC | contig_2 | 89456 | 90583 | - | Ni(II)/Co(II) efflux transporter per | plus | STRESS | METAL | COPPER/NICKEL | COPPER/NICKEL | EXACTX | 376 | 376 | 100 | 100 | 376 | ADF64798.1 | Ni(II)/Co(II) efflux transporter permease subunit NcrC |
| 18618_plasmid_AA831_1 | *Phytobacter diazotrophicus* | Pd-PT7 | 2 | ncrB | contig_2 | 90599 | 90865 | - | nickel-sensing transcriptional rep | plus | STRESS | METAL | NICKEL | NICKEL | EXACTX | 89 | 89 | 100 | 100 | 89 | ABF61435.1 | nickel-sensing transcriptional repressor NcrB |
| 18618_plasmid_AA831_1 | *Phytobacter diazotrophicus* | Pd-PT7 | 2 | ncrA | contig_2 | 90974 | 92269 | - | Metal Resistance | plus | STRESS | METAL | NICKEL | NICKEL | EXACTX | 432 | 432 | 100 | 100 | 432 | ABF61434.1 | Metal Resistance |
| 18618_plasmid_AA831_1 | *Phytobacter diazotrophicus* | Pd-PT7 | 2 | arsC | contig_2 | 129838 | 130260 | - | glutaredoxin-dependent arsenate | plus | STRESS | METAL | ARSENIC | ARSENATE | BLASTX | 141 | 141 | 100 | 99,29 | 141 | AAB09628.1 | glutaredoxin-dependent arsenate reductase |
| 18618_plasmid_AA831_1 | *Phytobacter diazotrophicus* | Pd-PT7 | 2 | arsB | contig_2 | 130276 | 131562 | - | arsenite efflux transporter membr | plus | STRESS | METAL | ARSENIC | ARSENITE | BLASTX | 429 | 429 | 100 | 98,37 | 429 | BAA24823.1 | arsenite efflux transporter membrane subunit ArsB |
| 18618_plasmid_AA831_1 | *Phytobacter diazotrophicus* | Pd-PT7 | 2 | arsA | contig_2 | 131614 | 133362 | - | arsenite efflux transporter ATPas | plus | STRESS | METAL | ARSENIC | ARSENITE | BLASTX | 583 | 583 | 100 | 99,14 | 583 | AAB09626.1 | arsenite efflux transporter ATPase subunit ArsA |
| 18618_plasmid_AA831_1 | *Phytobacter diazotrophicus* | Pd-PT7 | 2 | arsD | contig_2 | 133383 | 133742 | - | arsenite efflux transporter metall | plus | STRESS | METAL | ARSENIC | ARSENITE | BLASTX | 120 | 120 | 100 | 98,33 | 120 | AAB09625.1 | arsenite efflux transporter metallochaperone ArsD |
| 18618_plasmid_AA831_1 | *Phytobacter diazotrophicus* | Pd-PT7 | 2 | arsR | contig_2 | 133793 | 134143 | - | As(III)-sensing metalloregulatory | plus | STRESS | METAL | ARSENIC | ARSENIC | EXACTX | 117 | 117 | 100 | 100 | 117 | AAB09624.1 | As(III)-sensing metalloregulatory transcriptional repressor ArsR |

| | | | | | | | | | | | | | | | | | | | | | | |
|---|---|---|---|---|---|---|---|---|---|---|---|---|---|---|---|---|---|---|---|---|---|---|
| 18618_plasmid_AA831_2 | *Phytobacter diazotrophicus* | Pd-PT7 | 36 | terB | contig_3 | 19245 | 19697 | + | tellurium resistance membrane p | plus | STRESS | METAL | TELLURIUM | TELLURIUM | BLASTX | 151 | 151 | 100 | 94,7 | 151 | ACI12150.1 | tellurium resistance membrane protein TerB |
| 18618_plasmid_AA831_2 | *Phytobacter diazotrophicus* | Pd-PT7 | 36 | terC | contig_3 | 19724 | 20761 | + | tellurium resistance membrane p | plus | STRESS | METAL | TELLURIUM | TELLURIUM | BLASTX | 346 | 346 | 100 | 95,38 | 346 | AAA98291.1 | tellurium resistance membrane protein TerC |
| 18618_plasmid_AA831_2 | *Phytobacter diazotrophicus* | Pd-PT7 | 36 | terD | contig_3 | 20803 | 21378 | + | tellurium resistance membrane p | plus | STRESS | METAL | TELLURIUM | TELLURIUM | BLASTX | 192 | 192 | 100 | 95,83 | 192 | AAA98292.1 | tellurium resistance membrane protein TerD |
| 18618_plasmid_AA831_2 | *Phytobacter diazotrophicus* | Pd-PT7 | 36 | silS | contig_3 | 26601 | 28070 | - | copper/silver sensor histidine kin | plus | STRESS | METAL | COPPER/SILVER | COPPER/SILVER | BLASTX | 490 | 491 | 99,8 | 95,31 | 490 | SPD-PT96882.1 | copper/silver sensor histidine kinase SilS |
| 18618_plasmid_AA831_2 | *Phytobacter diazotrophicus* | Pd-PT7 | 36 | silR | contig_3 | 28066 | 28743 | - | copper/silver response regulator | plus | STRESS | METAL | COPPER/SILVER | COPPER/SILVER | BLASTX | 226 | 226 | 100 | 97,35 | 226 | SPD-PT96883.1 | copper/silver response regulator transcription factor SilR |
| 18618_plasmid_AA831_2 | *Phytobacter diazotrophicus* | Pd-PT7 | 36 | silC | contig_3 | 28933 | 30315 | + | Cu(+)/Ag(+) efflux RND transport | plus | STRESS | METAL | COPPER/SILVER | COPPER/SILVER | BLASTX | 461 | 461 | 100 | 97,4 | 461 | SPD-PT96884.1 | Cu(+)/Ag(+) efflux RND transporter outer membrane channel SilC |
| 18618_plasmid_AA831_2 | *Phytobacter diazotrophicus* | Pd-PT7 | 36 | silF | contig_3 | 30347 | 30697 | + | Cu(+)/Ag(+) efflux RND transport | plus | STRESS | METAL | COPPER/SILVER | COPPER/SILVER | BLASTX | 117 | 117 | 100 | 96,58 | 117 | KGL71342.1 | Cu(+)/Ag(+) efflux RND transporter periplasmic metallochaperone |
| 18618_plasmid_AA831_2 | *Phytobacter diazotrophicus* | Pd-PT7 | 36 | silB | contig_3 | 30814 | 32046 | + | Cu(+)/Ag(+) efflux RND transport | plus | STRESS | METAL | COPPER/SILVER | COPPER/SILVER | BLASTX | 411 | 430 | 95,58 | 97,81 | 411 | AAD11748.1 | Cu(+)/Ag(+) efflux RND transporter periplasmic adaptor subunit Si |
| 18618_plasmid_AA831_2 | *Phytobacter diazotrophicus* | Pd-PT7 | 36 | silA | contig_3 | 32116 | 35259 | + | Cu(+)/Ag(+) efflux RND transport | plus | STRESS | METAL | COPPER/SILVER | COPPER/SILVER | BLASTX | 1048 | 1048 | 100 | 98,57 | 1048 | AAD11749.1 | Cu(+)/Ag(+) efflux RND transporter permease subunit SilA |
| 18618_plasmid_AA831_2 | *Phytobacter diazotrophicus* | Pd-PT7 | 36 | arsC | contig_3 | 59954 | 60376 | - | glutaredoxin-dependent arsenate | plus | STRESS | METAL | ARSENIC | ARSENATE | BLASTX | 141 | 141 | 100 | 99,29 | 141 | AAB09628.1 | glutaredoxin-dependent arsenate reductase |
| 18618_plasmid_AA831_2 | *Phytobacter diazotrophicus* | Pd-PT7 | 36 | arsB | contig_3 | 60392 | 61678 | - | arsenite efflux transporter membr | plus | STRESS | METAL | ARSENIC | ARSENITE | BLASTX | 429 | 429 | 100 | 98,37 | 429 | BAA24823.1 | arsenite efflux transporter membrane subunit ArsB |
| 18618_plasmid_AA831_2 | *Phytobacter diazotrophicus* | Pd-PT7 | 36 | arsA | contig_3 | 61730 | 63478 | - | arsenite efflux transporter ATPas | plus | STRESS | METAL | ARSENIC | ARSENITE | BLASTX | 583 | 583 | 100 | 99,14 | 583 | AAB09626.1 | arsenite efflux transporter ATPase subunit ArsA |
| 18618_plasmid_AA831_2 | *Phytobacter diazotrophicus* | Pd-PT7 | 36 | arsD | contig_3 | 63499 | 63858 | - | arsenite efflux transporter metallc | plus | STRESS | METAL | ARSENIC | ARSENITE | BLASTX | 120 | 120 | 100 | 98,33 | 120 | AAB09625.1 | arsenite efflux transporter metallochaperone ArsD |
| 18618_plasmid_AA831_2 | *Phytobacter diazotrophicus* | Pd-PT7 | 36 | arsR | contig_3 | 63909 | 64259 | - | As(III)-sensing metalloregulatory | plus | STRESS | METAL | ARSENIC | ARSENIC | EXACTX | 117 | 117 | 100 | 100 | 117 | AAB09624.1 | As(III)-sensing metalloregulatory transcriptional repressor ArsR |
| 18674_chromosome | *Phytobacter diazotrophicus* | PD-PT1 | | pcoS | S23038_KC:i:2101614 | 993 | 2390 | - | copper resistance membrane spa | plus | STRESS | METAL | COPPER | COPPER | BLASTX | 466 | 466 | 100 | 98,71 | 466 | CAA58530.1 | copper resistance membrane spanning protein PcoS |
| 18674_chromosome | *Phytobacter diazotrophicus* | PD-PT1 | | pcoR | S23038_KC:i:2101614 | 2390 | 3067 | - | copper response regulator transc | plus | STRESS | METAL | COPPER | COPPER | BLASTX | 226 | 226 | 100 | 99,56 | 226 | CAA58529.1 | copper response regulator transcription factor PcoR |
| 18674_chromosome | *Phytobacter diazotrophicus* | PD-PT1 | | pcoD | S23038_KC:i:2101614 | 3125 | 4051 | - | copper resistance inner membrar | plus | STRESS | METAL | COPPER | COPPER | BLASTX | 309 | 309 | 100 | 99,68 | 309 | CAA58528.1 | copper resistance inner membrane protein PcoD |
| 18674_chromosome | *Phytobacter diazotrophicus* | PD-PT1 | | pcoC | S23038_KC:i:2101614 | 4059 | 4436 | - | copper resistance system metallc | plus | STRESS | METAL | COPPER | COPPER | EXACTX | 126 | 126 | 100 | 100 | 126 | CAA58527.1 | copper resistance system metallochaperone PcoC |
| 18674_chromosome | *Phytobacter diazotrophicus* | PD-PT1 | | pcoB | S23038_KC:i:2101614 | 4479 | 5366 | - | copper-binding protein PcoB | plus | STRESS | METAL | COPPER | COPPER | EXACTX | 296 | 296 | 100 | 100 | 296 | CAA58526.1 | copper-binding protein PcoB |
| 18674_chromosome | *Phytobacter diazotrophicus* | PD-PT1 | | pcoA | S23038_KC:i:2101614 | 5375 | 7189 | - | multicopper oxidase PcoA | plus | STRESS | METAL | COPPER | COPPER | EXACTX | 605 | 605 | 100 | 100 | 605 | CAA58525.1 | multicopper oxidase PcoA |
| 18674_chromosome | *Phytobacter diazotrophicus* | PD-PT1 | | silP | S23038_KC:i:2101614 | 9174 | 11642 | - | Ag(+)-translocating P-type ATPas | plus | STRESS | METAL | SILVER | SILVER | BLASTX | 823 | 824 | 100 | 98,3 | 824 | AAD11750.1 | Ag(+)-translocating P-type ATPase SilP |
| 18674_chromosome | *Phytobacter diazotrophicus* | PD-PT1 | | silA | S23038_KC:i:2101614 | 12270 | 15413 | - | Cu(+)/Ag(+) efflux RND transport | plus | STRESS | METAL | COPPER/SILVER | COPPER/SILVER | BLASTX | 1048 | 1048 | 100 | 99,33 | 1048 | AAD11749.1 | Cu(+)/Ag(+) efflux RND transporter permease subunit SilA |
| 18674_chromosome | *Phytobacter diazotrophicus* | PD-PT1 | | silB | S23038_KC:i:2101614 | 15427 | 16716 | - | Cu(+)/Ag(+) efflux RND transport | plus | STRESS | METAL | COPPER/SILVER | COPPER/SILVER | BLASTX | 430 | 430 | 100 | 96,28 | 430 | AAD11748.1 | Cu(+)/Ag(+) efflux RND transporter periplasmic adaptor subunit Si |
| 18674_chromosome | *Phytobacter diazotrophicus* | PD-PT1 | | silF | S23038_KC:i:2101614 | 16833 | 17183 | - | Cu(+)/Ag(+) efflux RND transport | plus | STRESS | METAL | COPPER/SILVER | COPPER/SILVER | BLASTX | 117 | 117 | 100 | 96,58 | 117 | KGL71342.1 | Cu(+)/Ag(+) efflux RND transporter periplasmic metallochaperone |
| 18674_chromosome | *Phytobacter diazotrophicus* | PD-PT1 | | silC | S23038_KC:i:2101614 | 17216 | 18598 | - | Cu(+)/Ag(+) efflux RND transport | plus | STRESS | METAL | COPPER/SILVER | COPPER/SILVER | BLASTX | 461 | 461 | 100 | 96,96 | 461 | SPD-PT96884.1 | Cu(+)/Ag(+) efflux RND transporter outer membrane channel SilC |
| 18674_chromosome | *Phytobacter diazotrophicus* | PD-PT1 | | silR | S23038_KC:i:2101614 | 18788 | 19465 | + | copper/silver response regulator | plus | STRESS | METAL | COPPER/SILVER | COPPER/SILVER | BLASTX | 226 | 226 | 100 | 97,79 | 226 | SPD-PT96883.1 | copper/silver response regulator transcription factor SilR |
| 18674_chromosome | *Phytobacter diazotrophicus* | PD-PT1 | | silS | S23038_KC:i:2101614 | 19461 | 20930 | + | copper/silver sensor histidine kin | plus | STRESS | METAL | COPPER/SILVER | COPPER/SILVER | BLASTX | 490 | 491 | 99,8 | 98,78 | 490 | SPD-PT96882.1 | copper/silver sensor histidine kinase SilS |
| 18674_chromosome | *Phytobacter diazotrophicus* | PD-PT1 | | arsC | S25740_KC:i:3686684 | 8674 | 9096 | + | glutaredoxin-dependent arsenate | plus | STRESS | METAL | ARSENIC | ARSENATE | BLASTX | 141 | 141 | 100 | 92,2 | 141 | BAA24824.1 | glutaredoxin-dependent arsenate reductase |
| 18674_chromosome | *Phytobacter diazotrophicus* | PD-PT1 | | fieF | S27644_KC:i:13586820 | 61242 | 62117 | + | CDF family cation-efflux transpor | plus | STRESS | METAL | NA | NA | BLASTX | 292 | 300 | 97,33 | 88,36 | 292 | BAE77395.1 | CDF family cation-efflux transporter FieF |
| 18674_chromosome | *Phytobacter diazotrophicus* | PD-PT1 | | oqxA | S27850_KC:i:1135995 | 6306 | 7478 | + | multidrug efflux RND transporter | core | AMR | AMR | PHENICOL/QUINOL | PHENICOL/QUINOL | BLASTX | 391 | 391 | 100 | 90,54 | 391 | WP_002914189. | multidrug efflux RND transporter periplasmic adaptor subunit Oqx |
| 18674_chromosome | *Phytobacter diazotrophicus* | PD-PT1 | | oqxB | S27850_KC:i:1135995 | 7505 | 10654 | + | multidrug efflux RND transporter | core | AMR | AMR | PHENICOL/QUINOL | PHENICOL/QUINOL | BLASTX | 1050 | 1050 | 100 | 97,05 | 1050 | WP_004174783. | multidrug efflux RND transporter permease subunit OqxB5 |
| 18674_plasmid_0 | *Phytobacter diazotrophicus* | PD-PT1 | 1 | blaTEM-1 | S10117_KC:i:2097353 | 7947 | 8804 | + | broad-spectrum class A beta-lact | core | AMR | AMR | BETA-LACTAM | BETA-LACTAM | ALLELEX | 286 | 286 | 100 | 100 | 286 | WP_000027057. | broad-spectrum class A beta-lactamase TEM-1 |
| 18674_plasmid_0 | *Phytobacter diazotrophicus* | PD-PT1 | 1 | merR | S10117_KC:i:2097353 | 15403 | 15828 | - | mercury resistance transcriptiona | plus | STRESS | METAL | MERCURY | MERCURY | BLASTX | 142 | 144 | 98,61 | 92,96 | 142 | CAA77320.1 | mercury resistance transcriptional regulator MerR |
| 18674_plasmid_0 | *Phytobacter diazotrophicus* | PD-PT1 | 1 | merT | S10117_KC:i:2097353 | 15918 | 16262 | + | mercuric transport protein MerT | plus | STRESS | METAL | MERCURY | MERCURY | BLASTX | 115 | 116 | 99,14 | 99,13 | 115 | CAA70196.1 | mercuric transport protein MerT |
| 18674_plasmid_0 | *Phytobacter diazotrophicus* | PD-PT1 | 1 | merA | S10117_KC:i:2097353 | 17048 | 18730 | + | mercury(II) reductase | plus | STRESS | METAL | MERCURY | MERCURY | BLASTX | 561 | 561 | 100 | 93,05 | 561 | ACU65296.1 | mercury(II) reductase |
| 18674_plasmid_0 | *Phytobacter diazotrophicus* | PD-PT1 | 1 | merD | S10117_KC:i:2097353 | 18751 | 19113 | + | mercury resistance co-regulator | plus | STRESS | METAL | MERCURY | MERCURY | BLASTX | 121 | 121 | 100 | 90,08 | 121 | AAC38221.1 | mercury resistance co-regulator MerD |
| 18674_plasmid_0 | *Phytobacter diazotrophicus* | PD-PT1 | 1 | merE | S10117_KC:i:2097353 | 19113 | 19346 | + | broad-spectrum mercury transpo | plus | STRESS | METAL | MERCURY | MERCURY | BLASTX | 78 | 78 | 100 | 96,15 | 78 | AAC38236.1 | broad-spectrum mercury transporter MerE |
| 18674_plasmid_0 | *Phytobacter diazotrophicus* | PD-PT1 | 1 | sul1 | S22557_KC:i:187834 | 28 | 864 | - | sulfonamide-resistant dihydropte | core | AMR | AMR | SULFONAMIDE | SULFONAMIDE | EXACTX | 279 | 279 | 100 | 100 | 279 | WP_000259031. | sulfonamide-resistant dihydropteroate synthase Sul1 |
| 18674_plasmid_0 | *Phytobacter diazotrophicus* | PD-PT1 | 1 | qacE | S22557_KC:i:187834 | 861 | 1133 | - | quaternary ammonium compoun | core | STRESS | BIOCIDE | QUATERNARY AMM | QUATERNARY AMM | PARTIAL_CO | 91 | 115 | 79,13 | 100 | 91 | WP_000679427. | quaternary ammonium compound efflux SMR transporter QacE de |
| 18674_plasmid_0 | *Phytobacter diazotrophicus* | PD-PT1 | 1 | blaDHA-7 | S256943_KC:i:1373717 | 1384 | 2520 | + | extended-spectrum class C beta- | core | AMR | AMR | BETA-LACTAM | CEPHALOSPORIN | ALLELEX | 379 | 379 | 100 | 100 | 379 | WP_058648119. | extended-spectrum class C beta-lactamase DHA-7 |
| 18674_plasmid_0 | *Phytobacter diazotrophicus* | PD-PT1 | 1 | qnrB4 | S256943_KC:i:1373717 | 6647 | 7288 | + | quinolone resistance pentapeptid | core | AMR | AMR | QUINOLONE | QUINOLONE | ALLELEX | 214 | 214 | 100 | 100 | 214 | WP_017900990. | quinolone resistance pentapeptide repeat protein QnrB4 |
| 18674_plasmid_0 | *Phytobacter diazotrophicus* | PD-PT1 | 1 | blaSHV-12 | S257027_KC:i:427630 | 3607 | 4464 | - | extended-spectrum class A beta-l | core | AMR | AMR | BETA-LACTAM | CEFIDEROCOL/CEF | ALLELEX | 286 | 286 | 100 | 100 | 286 | WP_002904004. | extended-spectrum class A beta-lactamase SHV-12 |
| 18674_plasmid_0 | *Phytobacter diazotrophicus* | PD-PT1 | 1 | ere(A) | S26170_KC:i:714353 | 334 | 1371 | - | EreA family erythromycin esteras | core | AMR | AMR | MACROLIDE | ERYTHROMYCIN | PARTIALX | 346 | 408 | 84,8 | 100 | 346 | WP_021566672. | EreA family erythromycin esterase |
| 18674_plasmid_0 | *Phytobacter diazotrophicus* | PD-PT1 | 1 | arr | S26170_KC:i:714353 | 2255 | 2665 | - | NAD(+)--rifampin ADP-ribosyltrar | core | AMR | AMR | RIFAMYCIN | RIFAMYCIN | EXACTX | 137 | 137 | 100 | 100 | 137 | WP_012695486. | NAD(+)--rifampin ADP-ribosyltransferase |
| 18674_plasmid_0 | *Phytobacter diazotrophicus* | PD-PT1 | 1 | aac(3)-IIg | S26170_KC:i:714353 | 2796 | 3602 | - | aminoglycoside N-acetyltransfera | core | AMR | AMR | AMINOGLYCOSIDE | GENTAMICIN | EXACTX | 269 | 269 | 100 | 100 | 269 | WP_012695485. | aminoglycoside N-acetyltransferase AAC(3)-IIg |
| 18674_plasmid_0 | *Phytobacter diazotrophicus* | PD-PT1 | 1 | aac(6')-IIc | S26170_KC:i:714353 | 5690 | 6268 | - | aminoglycoside N-acetyltransfera | core | AMR | AMR | AMINOGLYCOSIDE | GENTAMICIN/KANA | EXACTX | 193 | 193 | 100 | 100 | 193 | WP_012695484. | aminoglycoside N-acetyltransferase AAC(6')-IIc |
| 18681_chromosome | *Phytobacter diazotrophicus* | PD-PT1 | | silS | contig_1 | 2063438 | 2064907 | - | copper/silver sensor histidine kin | plus | STRESS | METAL | COPPER/SILVER | COPPER/SILVER | BLASTX | 490 | 491 | 99,8 | 98,78 | 490 | SPD-PT96882.1 | copper/silver sensor histidine kinase SilS |
| 18681_chromosome | *Phytobacter diazotrophicus* | PD-PT1 | | silR | contig_1 | 2064903 | 2065580 | - | copper/silver response regulator | plus | STRESS | METAL | COPPER/SILVER | COPPER/SILVER | BLASTX | 226 | 226 | 100 | 97,79 | 226 | SPD-PT96883.1 | copper/silver response regulator transcription factor SilR |
| 18681_chromosome | *Phytobacter diazotrophicus* | PD-PT1 | | silC | contig_1 | 2065770 | 2067152 | + | Cu(+)/Ag(+) efflux RND transport | plus | STRESS | METAL | COPPER/SILVER | COPPER/SILVER | BLASTX | 461 | 461 | 100 | 96,96 | 461 | SPD-PT96884.1 | Cu(+)/Ag(+) efflux RND transporter outer membrane channel SilC |
| 18681_chromosome | *Phytobacter diazotrophicus* | PD-PT1 | | silF | contig_1 | 2067185 | 2067535 | + | Cu(+)/Ag(+) efflux RND transport | plus | STRESS | METAL | COPPER/SILVER | COPPER/SILVER | BLASTX | 117 | 117 | 100 | 96,58 | 117 | KGL71342.1 | Cu(+)/Ag(+) efflux RND transporter periplasmic metallochaperone |
| 18681_chromosome | *Phytobacter diazotrophicus* | PD-PT1 | | silB | contig_1 | 2067652 | 2068941 | + | Cu(+)/Ag(+) efflux RND transport | plus | STRESS | METAL | COPPER/SILVER | COPPER/SILVER | BLASTX | 430 | 430 | 100 | 96,28 | 430 | AAD11748.1 | Cu(+)/Ag(+) efflux RND transporter periplasmic adaptor subunit Si |
| 18681_chromosome | *Phytobacter diazotrophicus* | PD-PT1 | | silA | contig_1 | 2068955 | 2072098 | + | Cu(+)/Ag(+) efflux RND transport | plus | STRESS | METAL | COPPER/SILVER | COPPER/SILVER | BLASTX | 1048 | 1048 | 100 | 99,33 | 1048 | AAD11749.1 | Cu(+)/Ag(+) efflux RND transporter permease subunit SilA |
| 18681_chromosome | *Phytobacter diazotrophicus* | PD-PT1 | | silP | contig_1 | 2072726 | 2075194 | + | Ag(+)-translocating P-type ATPas | plus | STRESS | METAL | SILVER | SILVER | BLASTX | 823 | 824 | 100 | 98,3 | 824 | AAD11750.1 | Ag(+)-translocating P-type ATPase SilP |
| 18681_chromosome | *Phytobacter diazotrophicus* | PD-PT1 | | pcoA | contig_1 | 2077179 | 2078993 | + | multicopper oxidase PcoA | plus | STRESS | METAL | COPPER | COPPER | EXACTX | 605 | 605 | 100 | 100 | 605 | CAA58525.1 | multicopper oxidase PcoA |
| 18681_chromosome | *Phytobacter diazotrophicus* | PD-PT1 | | pcoB | contig_1 | 2079002 | 2079889 | + | copper-binding protein PcoB | plus | STRESS | METAL | COPPER | COPPER | EXACTX | 296 | 296 | 100 | 100 | 296 | CAA58526.1 | copper-binding protein PcoB |
| 18681_chromosome | *Phytobacter diazotrophicus* | PD-PT1 | | pcoC | contig_1 | 2079932 | 2080309 | + | copper resistance system metallc | plus | STRESS | METAL | COPPER | COPPER | EXACTX | 126 | 126 | 100 | 100 | 126 | CAA58527.1 | copper resistance system metallochaperone PcoC |
| 18681_chromosome | *Phytobacter diazotrophicus* | PD-PT1 | | pcoD | contig_1 | 2080317 | 2081243 | + | copper resistance inner membrar | plus | STRESS | METAL | COPPER | COPPER | BLASTX | 309 | 309 | 100 | 99,68 | 309 | CAA58528.1 | copper resistance inner membrane protein PcoD |
| 18681_chromosome | *Phytobacter diazotrophicus* | PD-PT1 | | pcoR | contig_1 | 2081301 | 2081978 | + | copper response regulator transc | plus | STRESS | METAL | COPPER | COPPER | BLASTX | 226 | 226 | 100 | 99,56 | 226 | CAA58529.1 | copper response regulator transcription factor PcoR |
| 18681_chromosome | *Phytobacter diazotrophicus* | PD-PT1 | | pcoS | contig_1 | 2081978 | 2083375 | + | copper resistance membrane spa | plus | STRESS | METAL | COPPER | COPPER | BLASTX | 466 | 466 | 100 | 98,71 | 466 | CAA58530.1 | copper resistance membrane spanning protein PcoS |
| 18681_chromosome | *Phytobacter diazotrophicus* | PD-PT1 | | arsC | contig_1 | 2521766 | 2522188 | + | glutaredoxin-dependent arsenate | plus | STRESS | METAL | ARSENIC | ARSENATE | BLASTX | 141 | 141 | 100 | 92,2 | 141 | BAA24824.1 | glutaredoxin-dependent arsenate reductase |
| 18681_chromosome | *Phytobacter diazotrophicus* | PD-PT1 | | oqxA | contig_1 | 3257542 | 3258714 | + | multidrug efflux RND transporter | core | AMR | AMR | PHENICOL/QUINOL | PHENICOL/QUINOL | BLASTX | 391 | 391 | 100 | 90,54 | 391 | WP_002914189. | multidrug efflux RND transporter periplasmic adaptor subunit Oqx |
| 18681_chromosome | *Phytobacter diazotrophicus* | PD-PT1 | | oqxB | contig_1 | 3258741 | 3261890 | + | multidrug efflux RND transporter | core | AMR | AMR | PHENICOL/QUINOL | PHENICOL/QUINOL | BLASTX | 1050 | 1050 | 100 | 97,05 | 1050 | WP_004174783. | multidrug efflux RND transporter permease subunit OqxB5 |
| 18681_chromosome | *Phytobacter diazotrophicus* | PD-PT1 | | fieF | contig_1 | 5586117 | 5586992 | - | CDF family cation-efflux transpor | plus | STRESS | METAL | NA | NA | BLASTX | 292 | 300 | 97,33 | 88,36 | 292 | BAE77395.1 | CDF family cation-efflux transporter FieF |
| 18681_plasmid_1 | *Phytobacter diazotrophicus* | PD-PT1 | 1 | blaTEM-1 | contig_2 | 17602 | 18459 | + | broad-spectrum class A beta-lact | core | AMR | AMR | BETA-LACTAM | BETA-LACTAM | ALLELEX | 286 | 286 | 100 | 100 | 286 | WP_000027057. | broad-spectrum class A beta-lactamase TEM-1 |
| 18681_plasmid_1 | *Phytobacter diazotrophicus* | PD-PT1 | 1 | merR | contig_2 | 25058 | 25483 | - | mercury resistance transcriptiona | plus | STRESS | METAL | MERCURY | MERCURY | BLASTX | 142 | 144 | 98,61 | 92,96 | 142 | CAA77320.1 | mercury resistance transcriptional regulator MerR |
| 18681_plasmid_1 | *Phytobacter diazotrophicus* | PD-PT1 | 1 | merT | contig_2 | 25573 | 25917 | + | mercuric transport protein MerT | plus | STRESS | METAL | MERCURY | MERCURY | BLASTX | 115 | 116 | 99,14 | 99,13 | 115 | CAA70196.1 | mercuric transport protein MerT |
| 18681_plasmid_1 | *Phytobacter diazotrophicus* | PD-PT1 | 1 | merA | contig_2 | 26703 | 28385 | + | mercury(II) reductase | plus | STRESS | METAL | MERCURY | MERCURY | BLASTX | 561 | 561 | 100 | 93,05 | 561 | ACU65296.1 | mercury(II) reductase |
| 18681_plasmid_1 | *Phytobacter diazotrophicus* | PD-PT1 | 1 | merD | contig_2 | 28406 | 28768 | + | mercury resistance co-regulator | plus | STRESS | METAL | MERCURY | MERCURY | BLASTX | 121 | 121 | 100 | 90,08 | 121 | AAC38221.1 | mercury resistance co-regulator MerD |
| 18681_plasmid_1 | *Phytobacter diazotrophicus* | PD-PT1 | 1 | merE | contig_2 | 28768 | 29001 | + | broad-spectrum mercury transpo | plus | STRESS | METAL | MERCURY | MERCURY | BLASTX | 78 | 78 | 100 | 96,15 | 78 | AAC38236.1 | broad-spectrum mercury transporter MerE |
| 18681_plasmid_1 | *Phytobacter diazotrophicus* | PD-PT1 | 1 | aac(6')-IIc | contig_2 | 41392 | 41970 | + | aminoglycoside N-acetyltransfera | core | AMR | AMR | AMINOGLYCOSIDE | GENTAMICIN/KANA | EXACTX | 193 | 193 | 100 | 100 | 193 | WP_012695484. | aminoglycoside N-acetyltransferase AAC(6')-IIc |
| 18681_plasmid_1 | *Phytobacter diazotrophicus* | PD-PT1 | 1 | aac(3)-IIg | contig_2 | 44058 | 44864 | + | aminoglycoside N-acetyltransfera | core | AMR | AMR | AMINOGLYCOSIDE | GENTAMICIN | EXACTX | 269 | 269 | 100 | 100 | 269 | WP_012695485. | aminoglycoside N-acetyltransferase AAC(3)-IIg |
| 18681_plasmid_1 | *Phytobacter diazotrophicus* | PD-PT1 | 1 | arr | contig_2 | 44995 | 45405 | + | NAD(+)--rifampin ADP-ribosyltrar | core | AMR | AMR | RIFAMYCIN | RIFAMYCIN | EXACTX | 137 | 137 | 100 | 100 | 137 | WP_012695486. | NAD(+)--rifampin ADP-ribosyltransferase |
| 18681_plasmid_1 | *Phytobacter diazotrophicus* | PD-PT1 | 1 | ere(A) | contig_2 | 46289 | 47326 | + | EreA family erythromycin esteras | core | AMR | AMR | MACROLIDE | ERYTHROMYCIN | PARTIALX | 346 | 408 | 84,8 | 100 | 346 | WP_021566672. | EreA family erythromycin esterase |
| 18681_plasmid_1 | *Phytobacter diazotrophicus* | PD-PT1 | 1 | qacEdelta1 | contig_2 | 47512 | 47856 | + | quaternary ammonium compoun | core | STRESS | BIOCIDE | QUATERNARY AMM | QUATERNARY AMM | ALLELEX | 115 | 115 | 100 | 100 | 115 | WP_000679427. | quaternary ammonium compound efflux SMR transporter QacE de |
| 18681_plasmid_1 | *Phytobacter diazotrophicus* | PD-PT1 | 1 | sul1 | contig_2 | 47853 | 48689 | + | sulfonamide-resistant dihydropte | core | AMR | AMR | SULFONAMIDE | SULFONAMIDE | EXACTX | 279 | 279 | 100 | 100 | 279 | WP_000259031. | sulfonamide-resistant dihydropteroate synthase Sul1 |
| 18681_plasmid_1 | *Phytobacter diazotrophicus* | PD-PT1 | 1 | qnrB4 | contig_2 | 57413 | 58054 | - | quinolone resistance pentapeptid | core | AMR | AMR | QUINOLONE | QUINOLONE | ALLELEX | 214 | 214 | 100 | 100 | 214 | WP_017900990. | quinolone resistance pentapeptide repeat protein QnrB4 |
| 18681_plasmid_1 | *Phytobacter diazotrophicus* | PD-PT1 | 1 | blaDHA-7 | contig_2 | 62181 | 63317 | - | extended-spectrum class C beta- | core | AMR | AMR | BETA-LACTAM | CEPHALOSPORIN | ALLELEX | 379 | 379 | 100 | 100 | 379 | WP_058648119. | extended-spectrum class C beta-lactamase DHA-7 |
| 18681_plasmid_1 | *Phytobacter diazotrophicus* | PD-PT1 | 1 | qacE | contig_2 | 64613 | 64897 | + | quaternary ammonium compoun | core | STRESS | BIOCIDE | QUATERNARY AMM | QUATERNARY AMM | PARTIALX | 95 | 115 | 82,61 | 95,79 | 95 | WP_000679427. | quaternary ammonium compound efflux SMR transporter QacE de |
| 18681_plasmid_1 | *Phytobacter diazotrophicus* | PD-PT1 | 1 | sul1 | contig_2 | 64894 | 65730 | + | sulfonamide-resistant dihydropte | core | AMR | AMR | SULFONAMIDE | SULFONAMIDE | EXACTX | 279 | 279 | 100 | 100 | 279 | WP_000259031. | sulfonamide-resistant dihydropteroate synthase Sul1 |
| 18681_plasmid_1 | *Phytobacter diazotrophicus* | PD-PT1 | 1 | blaSHV-12 | contig_2 | 70724 | 71581 | - | extended-spectrum class A beta-l | core | AMR | AMR | BETA-LACTAM | CEFIDEROCOL/CEF | ALLELEX | 286 | 286 | 100 | 100 | 286 | WP_002904004. | extended-spectrum class A beta-lactamase SHV-12 |
| 18732_chromosome | *Phytobacter diazotrophicus* | PD-PT1 | | arsC | S11981_KC:i:5180045 | 41372 | 41794 | + | glutaredoxin-dependent arsenate | plus | STRESS | METAL | ARSENIC | ARSENATE | BLASTX | 141 | 141 | 100 | 92,2 | 141 | BAA24824.1 | glutaredoxin-dependent arsenate reductase |
| 18732_chromosome | *Phytobacter diazotrophicus* | PD-PT1 | | pcoS | S24201_KC:i:3080516 | 993 | 2390 | - | copper resistance membrane spa | plus | STRESS | METAL | COPPER | COPPER | BLASTX | 466 | 466 | 100 | 98,71 | 466 | CAA58530.1 | copper resistance membrane spanning protein PcoS |
| 18732_chromosome | *Phytobacter diazotrophicus* | PD-PT1 | | pcoR | S24201_KC:i:3080516 | 2390 | 3067 | - | copper response regulator transc | plus | STRESS | METAL | COPPER | COPPER | BLASTX | 226 | 226 | 100 | 99,56 | 226 | CAA58529.1 | copper response regulator transcription factor PcoR |
| 18732_chromosome | *Phytobacter diazotrophicus* | PD-PT1 | | pcoD | S24201_KC:i:3080516 | 3125 | 4051 | - | copper resistance inner membrar | plus | STRESS | METAL | COPPER | COPPER | BLASTX | 309 | 309 | 100 | 99,68 | 309 | CAA58528.1 | copper resistance inner membrane protein PcoD |
| 18732_chromosome | *Phytobacter diazotrophicus* | PD-PT1 | | pcoC | S24201_KC:i:3080516 | 4059 | 4436 | - | copper resistance system metallc | plus | STRESS | METAL | COPPER | COPPER | EXACTX | 126 | 126 | 100 | 100 | 126 | CAA58527.1 | copper resistance system metallochaperone PcoC |
| 18732_chromosome | *Phytobacter diazotrophicus* | PD-PT1 | | pcoB | S24201_KC:i:3080516 | 4479 | 5366 | - | copper-binding protein PcoB | plus | STRESS | METAL | COPPER | COPPER | EXACTX | 296 | 296 | 100 | 100 | 296 | CAA58526.1 | copper-binding protein PcoB |
| 18732_chromosome | *Phytobacter diazotrophicus* | PD-PT1 | | pcoA | S24201_KC:i:3080516 | 5375 | 7189 | - | multicopper oxidase PcoA | plus | STRESS | METAL | COPPER | COPPER | EXACTX | 605 | 605 | 100 | 100 | 605 | CAA58525.1 | multicopper oxidase PcoA |
| 18732_chromosome | *Phytobacter diazotrophicus* | PD-PT1 | | silP | S24201_KC:i:3080516 | 9174 | 11642 | - | Ag(+)-translocating P-type ATPas | plus | STRESS | METAL | SILVER | SILVER | BLASTX | 823 | 824 | 100 | 98,3 | 824 | AAD11750.1 | Ag(+)-translocating P-type ATPase SilP |
| 18732_chromosome | *Phytobacter diazotrophicus* | PD-PT1 | | silA | S24201_KC:i:3080516 | 12270 | 15413 | - | Cu(+)/Ag(+) efflux RND transport | plus | STRESS | METAL | COPPER/SILVER | COPPER/SILVER | BLASTX | 1048 | 1048 | 100 | 99,33 | 1048 | AAD11749.1 | Cu(+)/Ag(+) efflux RND transporter permease subunit SilA |
| 18732_chromosome | *Phytobacter diazotrophicus* | PD-PT1 | | silB | S24201_KC:i:3080516 | 15427 | 16716 | - | Cu(+)/Ag(+) efflux RND transport | plus | STRESS | METAL | COPPER/SILVER | COPPER/SILVER | BLASTX | 430 | 430 | 100 | 96,28 | 430 | AAD11748.1 | Cu(+)/Ag(+) efflux RND transporter periplasmic adaptor subunit Si |
| 18732_chromosome | *Phytobacter diazotrophicus* | PD-PT1 | | silF | S24201_KC:i:3080516 | 16833 | 17183 | - | Cu(+)/Ag(+) efflux RND transport | plus | STRESS | METAL | COPPER/SILVER | COPPER/SILVER | BLASTX | 117 | 117 | 100 | 96,58 | 117 | KGL71342.1 | Cu(+)/Ag(+) efflux RND transporter periplasmic metallochaperone |

| | | | | | | | | | | | | | | | | | | | | | | |
|---|---|---|---|---|---|---|---|---|---|---|---|---|---|---|---|---|---|---|---|---|---|---|
| 18732_chromosome | *Phytobacter diazotrophicus* | PD-PT1 | | silC | S24201_KC:i:3080516 | 17216 | 18598 | - | Cu(+)/Ag(+) efflux RND transport | plus | STRESS | METAL | COPPER/SILVER | COPPER/SILVER | BLASTX | 461 | 461 | 100 | 96,96 | 461 | SPD-PT96884.1 | Cu(+)/Ag(+) efflux RND transporter outer membrane channel SilC |
| 18732_chromosome | *Phytobacter diazotrophicus* | PD-PT1 | | silR | S24201_KC:i:3080516 | 18788 | 19465 | + | copper/silver response regulator | plus | STRESS | METAL | COPPER/SILVER | COPPER/SILVER | BLASTX | 226 | 226 | 100 | 97,79 | 226 | SPD-PT96883.1 | copper/silver response regulator transcription factor SilR |
| 18732_chromosome | *Phytobacter diazotrophicus* | PD-PT1 | | silS | S24201_KC:i:3080516 | 19461 | 20930 | + | copper/silver sensor histidine kina | plus | STRESS | METAL | COPPER/SILVER | COPPER/SILVER | BLASTX | 490 | 491 | 99,8 | 98,78 | 490 | SPD-PT96882.1 | copper/silver sensor histidine kinase SilS |
| 18732_chromosome | *Phytobacter diazotrophicus* | PD-PT1 | | fieF | S25509_KC:i:18757270 | 61242 | 62117 | + | CDF family cation-efflux transpor | plus | STRESS | METAL | NA | NA | BLASTX | 292 | 300 | 97,33 | 88,36 | 292 | BAE77395.1 | CDF family cation-efflux transporter FieF |
| 18732_chromosome | *Phytobacter diazotrophicus* | PD-PT1 | | oqxA | S25779_KC:i:1676105 | 6306 | 7478 | + | multidrug efflux RND transporter | core | AMR | AMR | PHENICOL/QUINOLO | PHENICOL/QUINOL | BLASTX | 391 | 391 | 100 | 90,54 | 391 | WP_002914189. | multidrug efflux RND transporter periplasmic adaptor subunit OqxA |
| 18732_chromosome | *Phytobacter diazotrophicus* | PD-PT1 | | oqxB | S25779_KC:i:1676105 | 7505 | 10654 | + | multidrug efflux RND transporter | core | AMR | AMR | PHENICOL/QUINOLO | PHENICOL/QUINOL | BLASTX | 1050 | 1050 | 100 | 97,05 | 1050 | WP_004174783. | multidrug efflux RND transporter permease subunit OqxB5 |
| 18732_plasmid_0 | *Phytobacter diazotrophicus* | PD-PT1 | 1 | blaDHA-7 | S11921_KC:i:4511270 | 1384 | 2520 | + | extended-spectrum class C beta- | core | AMR | AMR | BETA-LACTAM | CEPHALOSPORIN | ALLELEX | 379 | 379 | 100 | 100 | 379 | WP_058648119. | extended-spectrum class C beta-lactamase DHA-7 |
| 18732_plasmid_0 | *Phytobacter diazotrophicus* | PD-PT1 | 1 | qnrB4 | S11921_KC:i:4511270 | 6647 | 7288 | + | quinolone resistance pentapeptid | core | AMR | AMR | QUINOLONE | QUINOLONE | ALLELEX | 214 | 214 | 100 | 100 | 214 | WP_017900990. | quinolone resistance pentapeptide repeat protein QnrB4 |
| 18732_plasmid_0 | *Phytobacter diazotrophicus* | PD-PT1 | 1 | merE | S17081_KC:i:1352540 | 4388 | 4552 | - | broad-spectrum mercury transpor | plus | STRESS | METAL | MERCURY | MERCURY | PARTIAL_CO | 55 | 78 | 70,51 | 96,36 | 55 | AAC38236.1 | broad-spectrum mercury transporter MerE |
| 18732_plasmid_0 | *Phytobacter diazotrophicus* | PD-PT1 | 1 | sul1 | S18393_KC:i:584620 | 28 | 864 | - | sulfonamide-resistant dihydropter | core | AMR | AMR | SULFONAMIDE | SULFONAMIDE | EXACTX | 279 | 279 | 100 | 100 | 279 | WP_000259031. | sulfonamide-resistant dihydropteroate synthase Sul1 |
| 18732_plasmid_0 | *Phytobacter diazotrophicus* | PD-PT1 | 1 | qacE | S18393_KC:i:584620 | 861 | 1133 | - | quaternary ammonium compound | core | STRESS | BIOCIDE | QUATERNARY AMM | QUATERNARY AMM | PARTIAL_CO | 91 | 115 | 79,13 | 100 | 91 | WP_000679427. | quaternary ammonium compound efflux SMR transporter QacE de |
| 18732_plasmid_0 | *Phytobacter diazotrophicus* | PD-PT1 | 1 | blaSHV-12 | S20072_KC:i:1357223 | 150 | 1007 | + | extended-spectrum class A beta-l | core | AMR | AMR | BETA-LACTAM | CEFIDEROCOL/CEF | ALLELEX | 286 | 286 | 100 | 100 | 286 | WP_002904004. | extended-spectrum class A beta-lactamase SHV-12 |
| 18732_plasmid_0 | *Phytobacter diazotrophicus* | PD-PT1 | 1 | blaTEM-1 | S25407_KC:i:5209398 | 7947 | 8804 | + | broad-spectrum class A beta-lacta | core | AMR | AMR | BETA-LACTAM | BETA-LACTAM | ALLELEX | 286 | 286 | 100 | 100 | 286 | WP_000027057. | broad-spectrum class A beta-lactamase TEM-1 |
| 18732_plasmid_0 | *Phytobacter diazotrophicus* | PD-PT1 | 1 | merR | S25407_KC:i:5209398 | 15403 | 15828 | - | mercury resistance transcriptiona | plus | STRESS | METAL | MERCURY | MERCURY | BLASTX | 142 | 144 | 98,61 | 92,96 | 142 | CAA77320.1 | mercury resistance transcriptional regulator MerR |
| 18732_plasmid_0 | *Phytobacter diazotrophicus* | PD-PT1 | 1 | merT | S25407_KC:i:5209398 | 15918 | 16262 | + | mercuric transport protein MerT | plus | STRESS | METAL | MERCURY | MERCURY | BLASTX | 115 | 116 | 99,14 | 99,13 | 115 | CAA70196.1 | mercuric transport protein MerT |
| 18732_plasmid_0 | *Phytobacter diazotrophicus* | PD-PT1 | 1 | merA | S25407_KC:i:5209398 | 17048 | 18550 | + | mercury(II) reductase | plus | STRESS | METAL | MERCURY | MERCURY | PARTIAL_CO | 501 | 561 | 89,3 | 92,42 | 501 | ACU65296.1 | mercury(II) reductase |
| 18732_plasmid_0 | *Phytobacter diazotrophicus* | PD-PT1 | 1 | ere(A) | S25777_KC:i:2409837 | 334 | 1371 | - | EreA family erythromycin esteras | core | AMR | AMR | MACROLIDE | ERYTHROMYCIN | PARTIALX | 346 | 408 | 84,8 | 100 | 346 | WP_021566672. | EreA family erythromycin esterase |
| 18732_plasmid_0 | *Phytobacter diazotrophicus* | PD-PT1 | 1 | arr | S25777_KC:i:2409837 | 2255 | 2665 | - | NAD(+)--rifampin ADP-ribosyltran | core | AMR | AMR | RIFAMYCIN | RIFAMYCIN | EXACTX | 137 | 137 | 100 | 100 | 137 | WP_012695486. | NAD(+)--rifampin ADP-ribosyltransferase |
| 18732_plasmid_0 | *Phytobacter diazotrophicus* | PD-PT1 | 1 | aac(3)-IIg | S25777_KC:i:2409837 | 2796 | 3602 | - | aminoglycoside N-acetyltransfera | core | AMR | AMR | AMINOGLYCOSIDE | GENTAMICIN | EXACTX | 269 | 269 | 100 | 100 | 269 | WP_012695485. | aminoglycoside N-acetyltransferase AAC(3)-IIg |
| 18732_plasmid_0 | *Phytobacter diazotrophicus* | PD-PT1 | 1 | aac(6')-IIc | S25777_KC:i:2409837 | 5690 | 6268 | - | aminoglycoside N-acetyltransfera | core | AMR | AMR | AMINOGLYCOSIDE | GENTAMICIN/KANA | EXACTX | 193 | 193 | 100 | 100 | 193 | WP_012695484. | aminoglycoside N-acetyltransferase AAC(6')-IIc |
| 18732_plasmid_1 | *Phytobacter diazotrophicus* | PD-PT1 | 37 | merF | S394795_KC:i:10287 | 1466 | 1708 | - | mercury resistance system transp | plus | STRESS | METAL | MERCURY | MERCURY | EXACTX | 81 | 81 | 100 | 100 | 81 | ABA25986.1 | mercury resistance system transport protein MerF |
| 18732_plasmid_1 | *Phytobacter diazotrophicus* | PD-PT1 | 37 | merP | S394795_KC:i:10287 | 1717 | 1986 | - | mercury resistance system peripl | plus | STRESS | METAL | MERCURY | MERCURY | BLASTX | 90 | 91 | 98,9 | 93,33 | 90 | AAA98223.1 | mercury resistance system periplasmic binding protein MerP |
| 18732_plasmid_1 | *Phytobacter diazotrophicus* | PD-PT1 | 37 | merT | S394795_KC:i:10287 | 2005 | 2352 | - | mercuric transport protein MerT | plus | STRESS | METAL | MERCURY | MERCURY | BLASTX | 116 | 116 | 100 | 93,97 | 116 | AAA98222.1 | mercuric transport protein MerT |
| 18732_plasmid_1 | *Phytobacter diazotrophicus* | PD-PT1 | 37 | merR | S394795_KC:i:10287 | 2424 | 2705 | + | mercury resistance transcriptiona | plus | STRESS | METAL | MERCURY | MERCURY | PARTIAL_CO | 94 | 144 | 65,28 | 94,68 | 94 | CAA77320.1 | mercury resistance transcriptional regulator MerR |
| 18732_plasmid_1 | *Phytobacter diazotrophicus* | PD-PT1 | 37 | merE | S397336_KC:i:5900 | 1 | 165 | + | broad-spectrum mercury transpor | plus | STRESS | METAL | MERCURY | MERCURY | PARTIAL_CO | 55 | 78 | 70,51 | 100 | 55 | AAC38236.1 | broad-spectrum mercury transporter MerE |
| 18732_chromosome | *Phytobacter diazotrophicus* | PD-PT1 | | arsC | S11981_KC:i:5180045 | 41372 | 41794 | + | glutaredoxin-dependent arsenate | plus | STRESS | METAL | ARSENIC | ARSENATE | BLASTX | 141 | 141 | 100 | 92,2 | 141 | BAA24824.1 | glutaredoxin-dependent arsenate reductase |
| 18732_chromosome | *Phytobacter diazotrophicus* | PD-PT1 | | pcoS | S24201_KC:i:3080516 | 993 | 2390 | - | copper resistance membrane spa | plus | STRESS | METAL | COPPER | COPPER | BLASTX | 466 | 466 | 100 | 98,71 | 466 | CAA58530.1 | copper resistance membrane spanning protein PcoS |
| 18732_chromosome | *Phytobacter diazotrophicus* | PD-PT1 | | pcoR | S24201_KC:i:3080516 | 2390 | 3067 | - | copper response regulator transc | plus | STRESS | METAL | COPPER | COPPER | BLASTX | 226 | 226 | 100 | 99,56 | 226 | CAA58529.1 | copper response regulator transcription factor PcoR |
| 18732_chromosome | *Phytobacter diazotrophicus* | PD-PT1 | | pcoD | S24201_KC:i:3080516 | 3125 | 4051 | - | copper resistance inner membran | plus | STRESS | METAL | COPPER | COPPER | BLASTX | 309 | 309 | 100 | 99,68 | 309 | CAA58528.1 | copper resistance inner membrane protein PcoD |
| 18732_chromosome | *Phytobacter diazotrophicus* | PD-PT1 | | pcoC | S24201_KC:i:3080516 | 4059 | 4436 | - | copper resistance system metallo | plus | STRESS | METAL | COPPER | COPPER | EXACTX | 126 | 126 | 100 | 100 | 126 | CAA58527.1 | copper resistance system metallochaperone PcoC |
| 18732_chromosome | *Phytobacter diazotrophicus* | PD-PT1 | | pcoB | S24201_KC:i:3080516 | 4479 | 5366 | - | copper-binding protein PcoB | plus | STRESS | METAL | COPPER | COPPER | EXACTX | 296 | 296 | 100 | 100 | 296 | CAA58526.1 | copper-binding protein PcoB |
| 18732_chromosome | *Phytobacter diazotrophicus* | PD-PT1 | | pcoA | S24201_KC:i:3080516 | 5375 | 7189 | - | multicopper oxidase PcoA | plus | STRESS | METAL | COPPER | COPPER | EXACTX | 605 | 605 | 100 | 100 | 605 | CAA58525.1 | multicopper oxidase PcoA |
| 18732_chromosome | *Phytobacter diazotrophicus* | PD-PT1 | | silP | S24201_KC:i:3080516 | 9174 | 11642 | - | Ag(+)-translocating P-type ATPas | plus | STRESS | METAL | SILVER | SILVER | BLASTX | 823 | 824 | 100 | 98,3 | 824 | AAD11750.1 | Ag(+)-translocating P-type ATPase SilP |
| 18732_chromosome | *Phytobacter diazotrophicus* | PD-PT1 | | silA | S24201_KC:i:3080516 | 12270 | 15413 | - | Cu(+)/Ag(+) efflux RND transport | plus | STRESS | METAL | COPPER/SILVER | COPPER/SILVER | BLASTX | 1048 | 1048 | 100 | 99,33 | 1048 | AAD11749.1 | Cu(+)/Ag(+) efflux RND transporter permease subunit SilA |
| 18732_chromosome | *Phytobacter diazotrophicus* | PD-PT1 | | silB | S24201_KC:i:3080516 | 15427 | 16716 | - | Cu(+)/Ag(+) efflux RND transport | plus | STRESS | METAL | COPPER/SILVER | COPPER/SILVER | BLASTX | 430 | 430 | 100 | 96,28 | 430 | AAD11748.1 | Cu(+)/Ag(+) efflux RND transporter periplasmic adaptor subunit Si |
| 18732_chromosome | *Phytobacter diazotrophicus* | PD-PT1 | | silF | S24201_KC:i:3080516 | 16833 | 17183 | - | Cu(+)/Ag(+) efflux RND transport | plus | STRESS | METAL | COPPER/SILVER | COPPER/SILVER | BLASTX | 117 | 117 | 100 | 96,58 | 117 | KGL71342.1 | Cu(+)/Ag(+) efflux RND transporter periplasmic metallochaperone |
| 18732_chromosome | *Phytobacter diazotrophicus* | PD-PT1 | | silC | S24201_KC:i:3080516 | 17216 | 18598 | - | Cu(+)/Ag(+) efflux RND transport | plus | STRESS | METAL | COPPER/SILVER | COPPER/SILVER | BLASTX | 461 | 461 | 100 | 96,96 | 461 | SPD-PT96884.1 | Cu(+)/Ag(+) efflux RND transporter outer membrane channel SilC |
| 18732_chromosome | *Phytobacter diazotrophicus* | PD-PT1 | | silR | S24201_KC:i:3080516 | 18788 | 19465 | + | copper/silver response regulator | plus | STRESS | METAL | COPPER/SILVER | COPPER/SILVER | BLASTX | 226 | 226 | 100 | 97,79 | 226 | SPD-PT96883.1 | copper/silver response regulator transcription factor SilR |
| 18732_chromosome | *Phytobacter diazotrophicus* | PD-PT1 | | silS | S24201_KC:i:3080516 | 19461 | 20930 | + | copper/silver sensor histidine kina | plus | STRESS | METAL | COPPER/SILVER | COPPER/SILVER | BLASTX | 490 | 491 | 99,8 | 98,78 | 490 | SPD-PT96882.1 | copper/silver sensor histidine kinase SilS |
| 18732_chromosome | *Phytobacter diazotrophicus* | PD-PT1 | | fieF | S25509_KC:i:18757270 | 61242 | 62117 | + | CDF family cation-efflux transpor | plus | STRESS | METAL | NA | NA | BLASTX | 292 | 300 | 97,33 | 88,36 | 292 | BAE77395.1 | CDF family cation-efflux transporter FieF |
| 18732_chromosome | *Phytobacter diazotrophicus* | PD-PT1 | | oqxA | S25779_KC:i:1676105 | 6306 | 7478 | + | multidrug efflux RND transporter | core | AMR | AMR | PHENICOL/QUINOLO | PHENICOL/QUINOL | BLASTX | 391 | 391 | 100 | 90,54 | 391 | WP_002914189. | multidrug efflux RND transporter periplasmic adaptor subunit OqxA |
| 18732_chromosome | *Phytobacter diazotrophicus* | PD-PT1 | | oqxB | S25779_KC:i:1676105 | 7505 | 10654 | + | multidrug efflux RND transporter | core | AMR | AMR | PHENICOL/QUINOLO | PHENICOL/QUINOL | BLASTX | 1050 | 1050 | 100 | 97,05 | 1050 | WP_004174783. | multidrug efflux RND transporter permease subunit OqxB5 |
| 18732_chromosome | *Phytobacter diazotrophicus* | PD-PT1 | | arsC | S399236_KC:i:16521 | 4419 | 4841 | - | glutaredoxin-dependent arsenate | plus | STRESS | METAL | ARSENIC | ARSENATE | BLASTX | 141 | 141 | 100 | 99,29 | 141 | AAB09628.1 | glutaredoxin-dependent arsenate reductase |
| 18732_chromosome | *Phytobacter diazotrophicus* | PD-PT1 | | arsB | S399236_KC:i:16521 | 4857 | 5606 | - | arsenite efflux transporter membr | plus | STRESS | METAL | ARSENIC | ARSENITE | PARTIAL_CO | 250 | 429 | 58,28 | 98,4 | 250 | BAA24823.1 | arsenite efflux transporter membrane subunit ArsB |
| 18732_chromosome | *Phytobacter diazotrophicus* | PD-PT1 | | arsD | S409_KC:i:5572 | 186 | 545 | - | arsenite efflux transporter metallo | plus | STRESS | METAL | ARSENIC | ARSENITE | BLASTX | 120 | 120 | 100 | 98,33 | 120 | AAB09625.1 | arsenite efflux transporter metallochaperone ArsD |
| 18732_chromosome | *Phytobacter diazotrophicus* | PD-PT1 | | arsR | S409_KC:i:5572 | 596 | 946 | - | As(III)-sensing metalloregulatory | plus | STRESS | METAL | ARSENIC | ARSENIC | EXACTX | 117 | 117 | 100 | 100 | 117 | AAB09624.1 | As(III)-sensing metalloregulatory transcriptional repressor ArsR |
| 18732_chromosome | *Phytobacter diazotrophicus* | PD-PT1 | | arsA | S77663_KC:i:8091 | 3 | 1589 | + | arsenite efflux transporter ATPase | plus | STRESS | METAL | ARSENIC | ARSENITE | BLASTX | 529 | 583 | 90,74 | 99,05 | 529 | AAB09626.1 | arsenite efflux transporter ATPase subunit ArsA |
| 18754_chromosome | *Phytobacter diazotrophicus* | PD-PT2 | | pcoS | S11957_KC:i:2564068 | 1180 | 2577 | - | copper resistance membrane spa | plus | STRESS | METAL | COPPER | COPPER | BLASTX | 466 | 466 | 100 | 98,71 | 466 | CAA58530.1 | copper resistance membrane spanning protein PcoS |
| 18754_chromosome | *Phytobacter diazotrophicus* | PD-PT2 | | pcoR | S11957_KC:i:2564068 | 2577 | 3254 | - | copper response regulator transc | plus | STRESS | METAL | COPPER | COPPER | EXACTX | 226 | 226 | 100 | 100 | 226 | CAA58529.1 | copper response regulator transcription factor PcoR |
| 18754_chromosome | *Phytobacter diazotrophicus* | PD-PT2 | | pcoD | S11957_KC:i:2564068 | 3312 | 4238 | - | copper resistance inner membran | plus | STRESS | METAL | COPPER | COPPER | EXACTX | 309 | 309 | 100 | 100 | 309 | CAA58528.1 | copper resistance inner membrane protein PcoD |
| 18754_chromosome | *Phytobacter diazotrophicus* | PD-PT2 | | pcoC | S11957_KC:i:2564068 | 4246 | 4623 | - | copper resistance system metallo | plus | STRESS | METAL | COPPER | COPPER | EXACTX | 126 | 126 | 100 | 100 | 126 | CAA58527.1 | copper resistance system metallochaperone PcoC |
| 18754_chromosome | *Phytobacter diazotrophicus* | PD-PT2 | | pcoB | S11957_KC:i:2564068 | 4666 | 5553 | - | copper-binding protein PcoB | plus | STRESS | METAL | COPPER | COPPER | BLASTX | 296 | 296 | 100 | 99,66 | 296 | CAA58526.1 | copper-binding protein PcoB |
| 18754_chromosome | *Phytobacter diazotrophicus* | PD-PT2 | | pcoA | S11957_KC:i:2564068 | 5562 | 7376 | - | multicopper oxidase PcoA | plus | STRESS | METAL | COPPER | COPPER | EXACTX | 605 | 605 | 100 | 100 | 605 | CAA58525.1 | multicopper oxidase PcoA |
| 18754_chromosome | *Phytobacter diazotrophicus* | PD-PT2 | | silP | S11957_KC:i:2564068 | 9361 | 11835 | - | Ag(+)-translocating P-type ATPas | plus | STRESS | METAL | SILVER | SILVER | BLASTX | 825 | 824 | 100 | 96,37 | 826 | AAD11750.1 | Ag(+)-translocating P-type ATPase SilP |
| 18754_chromosome | *Phytobacter diazotrophicus* | PD-PT2 | | silA | S11957_KC:i:2564068 | 12463 | 15606 | - | Cu(+)/Ag(+) efflux RND transport | plus | STRESS | METAL | COPPER/SILVER | COPPER/SILVER | BLASTX | 1048 | 1048 | 100 | 99,24 | 1048 | AAD11749.1 | Cu(+)/Ag(+) efflux RND transporter permease subunit SilA |
| 18754_chromosome | *Phytobacter diazotrophicus* | PD-PT2 | | silB | S11957_KC:i:2564068 | 15620 | 16909 | - | Cu(+)/Ag(+) efflux RND transport | plus | STRESS | METAL | COPPER/SILVER | COPPER/SILVER | BLASTX | 430 | 430 | 100 | 96,98 | 430 | AAD11748.1 | Cu(+)/Ag(+) efflux RND transporter periplasmic adaptor subunit Si |
| 18754_chromosome | *Phytobacter diazotrophicus* | PD-PT2 | | silF | S11957_KC:i:2564068 | 17026 | 17376 | - | Cu(+)/Ag(+) efflux RND transport | plus | STRESS | METAL | COPPER/SILVER | COPPER/SILVER | BLASTX | 117 | 117 | 100 | 98,29 | 117 | KGL71342.1 | Cu(+)/Ag(+) efflux RND transporter periplasmic metallochaperone |
| 18754_chromosome | *Phytobacter diazotrophicus* | PD-PT2 | | silC | S11957_KC:i:2564068 | 17408 | 18790 | - | Cu(+)/Ag(+) efflux RND transport | plus | STRESS | METAL | COPPER/SILVER | COPPER/SILVER | EXACTX | 461 | 461 | 100 | 100 | 461 | SPD-PT96884.1 | Cu(+)/Ag(+) efflux RND transporter outer membrane channel SilC |
| 18754_chromosome | *Phytobacter diazotrophicus* | PD-PT2 | | silR | S11957_KC:i:2564068 | 18980 | 19657 | + | copper/silver response regulator | plus | STRESS | METAL | COPPER/SILVER | COPPER/SILVER | EXACTX | 226 | 226 | 100 | 100 | 226 | SPD-PT96883.1 | copper/silver response regulator transcription factor SilR |
| 18754_chromosome | *Phytobacter diazotrophicus* | PD-PT2 | | silS | S11957_KC:i:2564068 | 19653 | 21125 | + | copper/silver sensor histidine kina | plus | STRESS | METAL | COPPER/SILVER | COPPER/SILVER | BLASTX | 491 | 491 | 100 | 99,19 | 491 | SPD-PT96882.1 | copper/silver sensor histidine kinase SilS |
| 18754_chromosome | *Phytobacter diazotrophicus* | PD-PT2 | | silE | S11957_KC:i:2564068 | 21379 | 21807 | + | silver-binding protein SilE | plus | STRESS | METAL | SILVER | SILVER | BLASTX | 143 | 143 | 100 | 92,31 | 143 | AAD11743.1 | silver-binding protein SilE |
| 18754_chromosome | *Phytobacter diazotrophicus* | PD-PT2 | | arsC | S14151_KC:i:8219107 | 41403 | 41825 | + | glutaredoxin-dependent arsenate | plus | STRESS | METAL | ARSENIC | ARSENATE | BLASTX | 141 | 141 | 100 | 92,2 | 141 | BAA24824.1 | glutaredoxin-dependent arsenate reductase |
| 18754_chromosome | *Phytobacter diazotrophicus* | PD-PT2 | | ncrA | S20108_KC:i:31264586 | 144385 | 145680 | + | Metal Resistance | plus | STRESS | METAL | NICKEL | NICKEL | EXACTX | 432 | 432 | 100 | 100 | 432 | ABF61434.1 | Metal Resistance |
| 18754_chromosome | *Phytobacter diazotrophicus* | PD-PT2 | | ncrB | S20108_KC:i:31264586 | 145789 | 146055 | + | nickel-sensing transcriptional rep | plus | STRESS | METAL | NICKEL | NICKEL | EXACTX | 89 | 89 | 100 | 100 | 89 | ABF61435.1 | nickel-sensing transcriptional repressor NcrB |
| 18754_chromosome | *Phytobacter diazotrophicus* | PD-PT2 | | ncrC | S20108_KC:i:31264586 | 146071 | 147198 | + | Ni(II)/Co(II) efflux transporter perm | plus | STRESS | METAL | COPPER/NICKEL | COPPER/NICKEL | EXACTX | 376 | 376 | 100 | 100 | 376 | ADF64798.1 | Ni(II)/Co(II) efflux transporter permease subunit NcrC |
| 18754_chromosome | *Phytobacter diazotrophicus* | PD-PT2 | | ncrY | S20108_KC:i:31264586 | 147363 | 147782 | + | nickel resistance OB fold protein | plus | STRESS | METAL | NICKEL | NICKEL | EXACTX | 140 | 140 | 100 | 100 | 140 | ABF61437.1 | nickel resistance OB fold protein NcrY |
| 18754_chromosome | *Phytobacter diazotrophicus* | PD-PT2 | | fieF | S20430_KC:i:16640895 | 66655 | 67530 | - | CDF family cation-efflux transpor | plus | STRESS | METAL | NA | NA | BLASTX | 292 | 300 | 97,33 | 88,36 | 292 | BAE77395.1 | CDF family cation-efflux transporter FieF |
| 18754_chromosome | *Phytobacter diazotrophicus* | PD-PT2 | | oqxB | S21171_KC:i:24839919 | 23853 | 27002 | - | multidrug efflux RND transporter | core | AMR | AMR | PHENICOL/QUINOLO | PHENICOL/QUINOL | BLASTX | 1050 | 1050 | 100 | 97,05 | 1050 | WP_004174783. | multidrug efflux RND transporter permease subunit OqxB5 |
| 18754_chromosome | *Phytobacter diazotrophicus* | PD-PT2 | | oqxA | S21171_KC:i:24839919 | 27029 | 28201 | - | multidrug efflux RND transporter | core | AMR | AMR | PHENICOL/QUINOLO | PHENICOL/QUINOL | BLASTX | 391 | 391 | 100 | 90,54 | 391 | WP_002914189. | multidrug efflux RND transporter periplasmic adaptor subunit OqxA |
| 18791_chromosome | *Phytobacter diazotrophicus* | PD-PT2 | | oqxB | S14420_KC:i:26792291 | 23853 | 27002 | - | multidrug efflux RND transporter | core | AMR | AMR | PHENICOL/QUINOLO | PHENICOL/QUINOL | BLASTX | 1050 | 1050 | 100 | 97,05 | 1050 | WP_004174783. | multidrug efflux RND transporter permease subunit OqxB5 |
| 18791_chromosome | *Phytobacter diazotrophicus* | PD-PT2 | | oqxA | S14420_KC:i:26792291 | 27029 | 28201 | - | multidrug efflux RND transporter | core | AMR | AMR | PHENICOL/QUINOLO | PHENICOL/QUINOL | BLASTX | 391 | 391 | 100 | 90,54 | 391 | WP_002914189. | multidrug efflux RND transporter periplasmic adaptor subunit OqxA |
| 18791_chromosome | *Phytobacter diazotrophicus* | PD-PT2 | | arsC | S15026_KC:i:9243462 | 36874 | 37296 | - | glutaredoxin-dependent arsenate | plus | STRESS | METAL | ARSENIC | ARSENATE | BLASTX | 141 | 141 | 100 | 92,2 | 141 | BAA24824.1 | glutaredoxin-dependent arsenate reductase |
| 18791_chromosome | *Phytobacter diazotrophicus* | PD-PT2 | | ncrA | S15038_KC:i:36203271 | 144385 | 145680 | + | Metal Resistance | plus | STRESS | METAL | NICKEL | NICKEL | EXACTX | 432 | 432 | 100 | 100 | 432 | ABF61434.1 | Metal Resistance |
| 18791_chromosome | *Phytobacter diazotrophicus* | PD-PT2 | | ncrB | S15038_KC:i:36203271 | 145789 | 146055 | + | nickel-sensing transcriptional rep | plus | STRESS | METAL | NICKEL | NICKEL | EXACTX | 89 | 89 | 100 | 100 | 89 | ABF61435.1 | nickel-sensing transcriptional repressor NcrB |
| 18791_chromosome | *Phytobacter diazotrophicus* | PD-PT2 | | ncrC | S15038_KC:i:36203271 | 146071 | 147198 | + | Ni(II)/Co(II) efflux transporter perm | plus | STRESS | METAL | COPPER/NICKEL | COPPER/NICKEL | EXACTX | 376 | 376 | 100 | 100 | 376 | ADF64798.1 | Ni(II)/Co(II) efflux transporter permease subunit NcrC |
| 18791_chromosome | *Phytobacter diazotrophicus* | PD-PT2 | | ncrY | S15038_KC:i:36203271 | 147363 | 147782 | + | nickel resistance OB fold protein | plus | STRESS | METAL | NICKEL | NICKEL | EXACTX | 140 | 140 | 100 | 100 | 140 | ABF61437.1 | nickel resistance OB fold protein NcrY |
| 18791_chromosome | *Phytobacter diazotrophicus* | PD-PT2 | | fieF | S15044_KC:i:14076387 | 30887 | 31762 | + | CDF family cation-efflux transpor | plus | STRESS | METAL | NA | NA | BLASTX | 292 | 300 | 97,33 | 88,36 | 292 | BAE77395.1 | CDF family cation-efflux transporter FieF |
| 18791_chromosome | *Phytobacter diazotrophicus* | PD-PT2 | | silE | S8209_KC:i:2667019 | 1029 | 1457 | - | silver-binding protein SilE | plus | STRESS | METAL | SILVER | SILVER | BLASTX | 143 | 143 | 100 | 92,31 | 143 | AAD11743.1 | silver-binding protein SilE |
| 18791_chromosome | *Phytobacter diazotrophicus* | PD-PT2 | | silS | S8209_KC:i:2667019 | 1711 | 3183 | - | copper/silver sensor histidine kina | plus | STRESS | METAL | COPPER/SILVER | COPPER/SILVER | BLASTX | 491 | 491 | 100 | 99,19 | 491 | SPD-PT96882.1 | copper/silver sensor histidine kinase SilS |
| 18791_chromosome | *Phytobacter diazotrophicus* | PD-PT2 | | silR | S8209_KC:i:2667019 | 3179 | 3856 | - | copper/silver response regulator | plus | STRESS | METAL | COPPER/SILVER | COPPER/SILVER | EXACTX | 226 | 226 | 100 | 100 | 226 | SPD-PT96883.1 | copper/silver response regulator transcription factor SilR |
| 18791_chromosome | *Phytobacter diazotrophicus* | PD-PT2 | | silC | S8209_KC:i:2667019 | 4046 | 5428 | + | Cu(+)/Ag(+) efflux RND transport | plus | STRESS | METAL | COPPER/SILVER | COPPER/SILVER | EXACTX | 461 | 461 | 100 | 100 | 461 | SPD-PT96884.1 | Cu(+)/Ag(+) efflux RND transporter outer membrane channel SilC |
| 18791_chromosome | *Phytobacter diazotrophicus* | PD-PT2 | | silF | S8209_KC:i:2667019 | 5460 | 5810 | + | Cu(+)/Ag(+) efflux RND transport | plus | STRESS | METAL | COPPER/SILVER | COPPER/SILVER | BLASTX | 117 | 117 | 100 | 98,29 | 117 | KGL71342.1 | Cu(+)/Ag(+) efflux RND transporter periplasmic metallochaperone |
| 18791_chromosome | *Phytobacter diazotrophicus* | PD-PT2 | | silB | S8209_KC:i:2667019 | 5927 | 7216 | + | Cu(+)/Ag(+) efflux RND transport | plus | STRESS | METAL | COPPER/SILVER | COPPER/SILVER | BLASTX | 430 | 430 | 100 | 96,98 | 430 | AAD11748.1 | Cu(+)/Ag(+) efflux RND transporter periplasmic adaptor subunit Si |
| 18791_chromosome | *Phytobacter diazotrophicus* | PD-PT2 | | silA | S8209_KC:i:2667019 | 7230 | 10373 | + | Cu(+)/Ag(+) efflux RND transport | plus | STRESS | METAL | COPPER/SILVER | COPPER/SILVER | BLASTX | 1048 | 1048 | 100 | 99,24 | 1048 | AAD11749.1 | Cu(+)/Ag(+) efflux RND transporter permease subunit SilA |
| 18791_chromosome | *Phytobacter diazotrophicus* | PD-PT2 | | silP | S8209_KC:i:2667019 | 11001 | 13475 | + | Ag(+)-translocating P-type ATPas | plus | STRESS | METAL | SILVER | SILVER | BLASTX | 825 | 824 | 100 | 96,37 | 826 | AAD11750.1 | Ag(+)-translocating P-type ATPase SilP |
| 18791_chromosome | *Phytobacter diazotrophicus* | PD-PT2 | | pcoA | S8209_KC:i:2667019 | 15460 | 17274 | + | multicopper oxidase PcoA | plus | STRESS | METAL | COPPER | COPPER | EXACTX | 605 | 605 | 100 | 100 | 605 | CAA58525.1 | multicopper oxidase PcoA |
| 18791_chromosome | *Phytobacter diazotrophicus* | PD-PT2 | | pcoB | S8209_KC:i:2667019 | 17283 | 18170 | + | copper-binding protein PcoB | plus | STRESS | METAL | COPPER | COPPER | BLASTX | 296 | 296 | 100 | 99,66 | 296 | CAA58526.1 | copper-binding protein PcoB |
| 18791_chromosome | *Phytobacter diazotrophicus* | PD-PT2 | | pcoC | S8209_KC:i:2667019 | 18213 | 18590 | + | copper resistance system metallo | plus | STRESS | METAL | COPPER | COPPER | EXACTX | 126 | 126 | 100 | 100 | 126 | CAA58527.1 | copper resistance system metallochaperone PcoC |
| 18791_chromosome | *Phytobacter diazotrophicus* | PD-PT2 | | pcoD | S8209_KC:i:2667019 | 18598 | 19524 | + | copper resistance inner membran | plus | STRESS | METAL | COPPER | COPPER | EXACTX | 309 | 309 | 100 | 100 | 309 | CAA58528.1 | copper resistance inner membrane protein PcoD |
| 18791_chromosome | *Phytobacter diazotrophicus* | PD-PT2 | | pcoR | S8209_KC:i:2667019 | 19582 | 20259 | + | copper response regulator transc | plus | STRESS | METAL | COPPER | COPPER | EXACTX | 226 | 226 | 100 | 100 | 226 | CAA58529.1 | copper response regulator transcription factor PcoR |
| 18791_chromosome | *Phytobacter diazotrophicus* | PD-PT2 | | pcoS | S8209_KC:i:2667019 | 20259 | 21656 | + | copper resistance membrane spa | plus | STRESS | METAL | COPPER | COPPER | BLASTX | 466 | 466 | 100 | 98,71 | 466 | CAA58530.1 | copper resistance membrane spanning protein PcoS |

| | | | | | | | | | | | | | | | | | | | | | | |
|---|---|---|---|---|---|---|---|---|---|---|---|---|---|---|---|---|---|---|---|---|---|---|
| 18794_chromosome | *Phytobacter diazotrophicus* | PD-PT2 | | silE | contig_1 | 2189540 | 2189968 | - | silver-binding protein SilE | plus | STRESS | METAL | SILVER | SILVER | BLASTX | 143 | 143 | 100 | 92,31 | 143 | AAD11743.1 | silver-binding protein SilE |
| 18794_chromosome | *Phytobacter diazotrophicus* | PD-PT2 | | silS | contig_1 | 2190222 | 2191694 | - | copper/silver sensor histidine kina | plus | STRESS | METAL | COPPER/SILVER | COPPER/SILVER | BLASTX | 491 | 491 | 100 | 99,19 | 491 | SPD-PT96882.1 | copper/silver sensor histidine kinase SilS |
| 18794_chromosome | *Phytobacter diazotrophicus* | PD-PT2 | | silR | contig_1 | 2191690 | 2192367 | - | copper/silver response regulator | plus | STRESS | METAL | COPPER/SILVER | COPPER/SILVER | EXACTX | 226 | 226 | 100 | 100 | 226 | SPD-PT96883.1 | copper/silver response regulator transcription factor SilR |
| 18794_chromosome | *Phytobacter diazotrophicus* | PD-PT2 | | silC | contig_1 | 2192557 | 2193939 | + | Cu(+)/Ag(+) efflux RND transport | plus | STRESS | METAL | COPPER/SILVER | COPPER/SILVER | EXACTX | 461 | 461 | 100 | 100 | 461 | SPD-PT96884.1 | Cu(+)/Ag(+) efflux RND transporter outer membrane channel SilC |
| 18794_chromosome | *Phytobacter diazotrophicus* | PD-PT2 | | silF | contig_1 | 2193971 | 2194321 | + | Cu(+)/Ag(+) efflux RND transport | plus | STRESS | METAL | COPPER/SILVER | COPPER/SILVER | BLASTX | 117 | 117 | 100 | 98,29 | 117 | KGL71342.1 | Cu(+)/Ag(+) efflux RND transporter periplasmic metallochaperone |
| 18794_chromosome | *Phytobacter diazotrophicus* | PD-PT2 | | silB | contig_1 | 2194438 | 2195727 | + | Cu(+)/Ag(+) efflux RND transport | plus | STRESS | METAL | COPPER/SILVER | COPPER/SILVER | BLASTX | 430 | 430 | 100 | 96,98 | 430 | AAD11748.1 | Cu(+)/Ag(+) efflux RND transporter periplasmic adaptor subunit Si |
| 18794_chromosome | *Phytobacter diazotrophicus* | PD-PT2 | | silA | contig_1 | 2195741 | 2198884 | + | Cu(+)/Ag(+) efflux RND transport | plus | STRESS | METAL | COPPER/SILVER | COPPER/SILVER | BLASTX | 1048 | 1048 | 100 | 99,24 | 1048 | AAD11749.1 | Cu(+)/Ag(+) efflux RND transporter permease subunit SilA |
| 18794_chromosome | *Phytobacter diazotrophicus* | PD-PT2 | | silP | contig_1 | 2199512 | 2201986 | + | Ag(+)-translocating P-type ATPas | plus | STRESS | METAL | SILVER | SILVER | BLASTX | 825 | 824 | 100 | 96,37 | 826 | AAD11750.1 | Ag(+)-translocating P-type ATPase SilP |
| 18794_chromosome | *Phytobacter diazotrophicus* | PD-PT2 | | pcoA | contig_1 | 2203971 | 2205785 | + | multicopper oxidase PcoA | plus | STRESS | METAL | COPPER | COPPER | EXACTX | 605 | 605 | 100 | 100 | 605 | CAA58525.1 | multicopper oxidase PcoA |
| 18794_chromosome | *Phytobacter diazotrophicus* | PD-PT2 | | pcoB | contig_1 | 2205794 | 2206681 | + | copper-binding protein PcoB | plus | STRESS | METAL | COPPER | COPPER | BLASTX | 296 | 296 | 100 | 99,66 | 296 | CAA58526.1 | copper-binding protein PcoB |
| 18794_chromosome | *Phytobacter diazotrophicus* | PD-PT2 | | pcoC | contig_1 | 2206724 | 2207101 | + | copper resistance system metallo | plus | STRESS | METAL | COPPER | COPPER | EXACTX | 126 | 126 | 100 | 100 | 126 | CAA58527.1 | copper resistance system metallochaperone PcoC |
| 18794_chromosome | *Phytobacter diazotrophicus* | PD-PT2 | | pcoD | contig_1 | 2207109 | 2208035 | + | copper resistance inner membran | plus | STRESS | METAL | COPPER | COPPER | EXACTX | 309 | 309 | 100 | 100 | 309 | CAA58528.1 | copper resistance inner membrane protein PcoD |
| 18794_chromosome | *Phytobacter diazotrophicus* | PD-PT2 | | pcoR | contig_1 | 2208093 | 2208770 | + | copper response regulator transc | plus | STRESS | METAL | COPPER | COPPER | EXACTX | 226 | 226 | 100 | 100 | 226 | CAA58529.1 | copper response regulator transcription factor PcoR |
| 18794_chromosome | *Phytobacter diazotrophicus* | PD-PT2 | | pcoS | contig_1 | 2208770 | 2210167 | + | copper resistance membrane spa | plus | STRESS | METAL | COPPER | COPPER | BLASTX | 466 | 466 | 100 | 98,71 | 466 | CAA58530.1 | copper resistance membrane spanning protein PcoS |
| 18794_chromosome | *Phytobacter diazotrophicus* | PD-PT2 | | arsC | contig_1 | 2685492 | 2685914 | + | glutaredoxin-dependent arsenate | plus | STRESS | METAL | ARSENIC | ARSENATE | BLASTX | 141 | 141 | 100 | 92,2 | 141 | BAA24824.1 | glutaredoxin-dependent arsenate reductase |
| 18794_chromosome | *Phytobacter diazotrophicus* | PD-PT2 | | ncrY | contig_1 | 2969926 | 2970345 | - | nickel resistance OB fold protein | plus | STRESS | METAL | NICKEL | NICKEL | EXACTX | 140 | 140 | 100 | 100 | 140 | ABF61437.1 | nickel resistance OB fold protein NcrY |
| 18794_chromosome | *Phytobacter diazotrophicus* | PD-PT2 | | ncrC | contig_1 | 2970510 | 2971637 | - | Ni(II)/Co(II) efflux transporter perm | plus | STRESS | METAL | COPPER/NICKEL | COPPER/NICKEL | EXACTX | 376 | 376 | 100 | 100 | 376 | ADF64798.1 | Ni(II)/Co(II) efflux transporter permease subunit NcrC |
| 18794_chromosome | *Phytobacter diazotrophicus* | PD-PT2 | | ncrB | contig_1 | 2971653 | 2971919 | - | nickel-sensing transcriptional rep | plus | STRESS | METAL | NICKEL | NICKEL | EXACTX | 89 | 89 | 100 | 100 | 89 | ABF61435.1 | nickel-sensing transcriptional repressor NcrB |
| 18794_chromosome | *Phytobacter diazotrophicus* | PD-PT2 | | ncrA | contig_1 | 2972028 | 2973323 | - | Metal Resistance | plus | STRESS | METAL | NICKEL | NICKEL | EXACTX | 432 | 432 | 100 | 100 | 432 | ABF61434.1 | Metal Resistance |
| 18794_chromosome | *Phytobacter diazotrophicus* | PD-PT2 | | oqxA | contig_1 | 3482982 | 3484154 | + | multidrug efflux RND transporter | core | AMR | AMR | PHENICOL/QUINOLO | PHENICOL/QUINOL | BLASTX | 391 | 391 | 100 | 90,54 | 391 | WP_002914189. | multidrug efflux RND transporter periplasmic adaptor subunit OqxA |
| 18794_chromosome | *Phytobacter diazotrophicus* | PD-PT2 | | oqxB | contig_1 | 3484181 | 3487330 | + | multidrug efflux RND transporter | core | AMR | AMR | PHENICOL/QUINOLO | PHENICOL/QUINOL | BLASTX | 1050 | 1050 | 100 | 97,05 | 1050 | WP_004174783. | multidrug efflux RND transporter permease subunit OqxB5 |
| 18794_chromosome | *Phytobacter diazotrophicus* | PD-PT2 | | fieF | contig_1 | 5825720 | 5826595 | - | CDF family cation-efflux transpor | plus | STRESS | METAL | NA | NA | BLASTX | 292 | 300 | 97,33 | 88,36 | 292 | BAE77395.1 | CDF family cation-efflux transporter FieF |
| 18828_chromosome | *Phytobacter diazotrophicus* | PD-PT1a | | silS | contig_2 | 2062366 | 2063835 | - | copper/silver sensor histidine kina | plus | STRESS | METAL | COPPER/SILVER | COPPER/SILVER | BLASTX | 490 | 491 | 99,8 | 98,78 | 490 | SPD-PT96882.1 | copper/silver sensor histidine kinase SilS |
| 18828_chromosome | *Phytobacter diazotrophicus* | PD-PT1a | | silR | contig_2 | 2063831 | 2064508 | - | copper/silver response regulator | plus | STRESS | METAL | COPPER/SILVER | COPPER/SILVER | BLASTX | 226 | 226 | 100 | 97,79 | 226 | SPD-PT96883.1 | copper/silver response regulator transcription factor SilR |
| 18828_chromosome | *Phytobacter diazotrophicus* | PD-PT1a | | silC | contig_2 | 2064698 | 2066080 | + | Cu(+)/Ag(+) efflux RND transport | plus | STRESS | METAL | COPPER/SILVER | COPPER/SILVER | BLASTX | 461 | 461 | 100 | 96,96 | 461 | SPD-PT96884.1 | Cu(+)/Ag(+) efflux RND transporter outer membrane channel SilC |
| 18828_chromosome | *Phytobacter diazotrophicus* | PD-PT1a | | silF | contig_2 | 2066113 | 2066463 | + | Cu(+)/Ag(+) efflux RND transport | plus | STRESS | METAL | COPPER/SILVER | COPPER/SILVER | BLASTX | 117 | 117 | 100 | 96,58 | 117 | KGL71342.1 | Cu(+)/Ag(+) efflux RND transporter periplasmic metallochaperone |
| 18828_chromosome | *Phytobacter diazotrophicus* | PD-PT1a | | silB | contig_2 | 2066580 | 2067869 | + | Cu(+)/Ag(+) efflux RND transport | plus | STRESS | METAL | COPPER/SILVER | COPPER/SILVER | BLASTX | 430 | 430 | 100 | 96,28 | 430 | AAD11748.1 | Cu(+)/Ag(+) efflux RND transporter periplasmic adaptor subunit Si |
| 18828_chromosome | *Phytobacter diazotrophicus* | PD-PT1a | | silA | contig_2 | 2067883 | 2071026 | + | Cu(+)/Ag(+) efflux RND transport | plus | STRESS | METAL | COPPER/SILVER | COPPER/SILVER | BLASTX | 1048 | 1048 | 100 | 99,33 | 1048 | AAD11749.1 | Cu(+)/Ag(+) efflux RND transporter permease subunit SilA |
| 18828_chromosome | *Phytobacter diazotrophicus* | PD-PT1a | | silP | contig_2 | 2071654 | 2074122 | + | Ag(+)-translocating P-type ATPas | plus | STRESS | METAL | SILVER | SILVER | BLASTX | 823 | 824 | 100 | 98,3 | 824 | AAD11750.1 | Ag(+)-translocating P-type ATPase SilP |
| 18828_chromosome | *Phytobacter diazotrophicus* | PD-PT1a | | pcoA | contig_2 | 2076107 | 2077921 | + | multicopper oxidase PcoA | plus | STRESS | METAL | COPPER | COPPER | EXACTX | 605 | 605 | 100 | 100 | 605 | CAA58525.1 | multicopper oxidase PcoA |
| 18828_chromosome | *Phytobacter diazotrophicus* | PD-PT1a | | pcoB | contig_2 | 2077930 | 2078817 | + | copper-binding protein PcoB | plus | STRESS | METAL | COPPER | COPPER | EXACTX | 296 | 296 | 100 | 100 | 296 | CAA58526.1 | copper-binding protein PcoB |
| 18828_chromosome | *Phytobacter diazotrophicus* | PD-PT1a | | pcoC | contig_2 | 2078860 | 2079237 | + | copper resistance system metallo | plus | STRESS | METAL | COPPER | COPPER | EXACTX | 126 | 126 | 100 | 100 | 126 | CAA58527.1 | copper resistance system metallochaperone PcoC |
| 18828_chromosome | *Phytobacter diazotrophicus* | PD-PT1a | | pcoD | contig_2 | 2079245 | 2080171 | + | copper resistance inner membran | plus | STRESS | METAL | COPPER | COPPER | BLASTX | 309 | 309 | 100 | 99,68 | 309 | CAA58528.1 | copper resistance inner membrane protein PcoD |
| 18828_chromosome | *Phytobacter diazotrophicus* | PD-PT1a | | pcoR | contig_2 | 2080229 | 2080906 | + | copper response regulator transc | plus | STRESS | METAL | COPPER | COPPER | BLASTX | 226 | 226 | 100 | 99,56 | 226 | CAA58529.1 | copper response regulator transcription factor PcoR |
| 18828_chromosome | *Phytobacter diazotrophicus* | PD-PT1a | | pcoS | contig_2 | 2080906 | 2082303 | + | copper resistance membrane spa | plus | STRESS | METAL | COPPER | COPPER | BLASTX | 466 | 466 | 100 | 98,71 | 466 | CAA58530.1 | copper resistance membrane spanning protein PcoS |
| 18828_chromosome | *Phytobacter diazotrophicus* | PD-PT1a | | arsC | contig_2 | 2520694 | 2521116 | + | glutaredoxin-dependent arsenate | plus | STRESS | METAL | ARSENIC | ARSENATE | BLASTX | 141 | 141 | 100 | 92,2 | 141 | BAA24824.1 | glutaredoxin-dependent arsenate reductase |
| 18828_chromosome | *Phytobacter diazotrophicus* | PD-PT1a | | oqxA | contig_2 | 3263169 | 3264341 | + | multidrug efflux RND transporter | core | AMR | AMR | PHENICOL/QUINOLO | PHENICOL/QUINOL | BLASTX | 391 | 391 | 100 | 90,54 | 391 | WP_002914189. | multidrug efflux RND transporter periplasmic adaptor subunit OqxA |
| 18828_chromosome | *Phytobacter diazotrophicus* | PD-PT1a | | oqxB | contig_2 | 3264368 | 3267517 | + | multidrug efflux RND transporter | core | AMR | AMR | PHENICOL/QUINOLO | PHENICOL/QUINOL | BLASTX | 1050 | 1050 | 100 | 97,05 | 1050 | WP_004174783. | multidrug efflux RND transporter permease subunit OqxB5 |
| 18828_chromosome | *Phytobacter diazotrophicus* | PD-PT1a | | fieF | contig_2 | 5626455 | 5627330 | - | CDF family cation-efflux transpor | plus | STRESS | METAL | NA | NA | BLASTX | 292 | 300 | 97,33 | 88,36 | 292 | BAE77395.1 | CDF family cation-efflux transporter FieF |
| 18828_plasmid_1 | *Phytobacter diazotrophicus* | PD-PT1a | 1 | blaTEM-1 | contig_1 | 17692 | 18549 | + | broad-spectrum class A beta-lacta | core | AMR | AMR | BETA-LACTAM | BETA-LACTAM | ALLELEX | 286 | 286 | 100 | 100 | 286 | WP_000027057. | broad-spectrum class A beta-lactamase TEM-1 |
| 18828_plasmid_1 | *Phytobacter diazotrophicus* | PD-PT1a | 1 | merR | contig_1 | 25148 | 25573 | - | mercury resistance transcriptiona | plus | STRESS | METAL | MERCURY | MERCURY | BLASTX | 142 | 144 | 98,61 | 92,96 | 142 | CAA77320.1 | mercury resistance transcriptional regulator MerR |
| 18828_plasmid_1 | *Phytobacter diazotrophicus* | PD-PT1a | 1 | merT | contig_1 | 25663 | 26007 | + | mercuric transport protein MerT | plus | STRESS | METAL | MERCURY | MERCURY | BLASTX | 115 | 116 | 99,14 | 99,13 | 115 | CAA70196.1 | mercuric transport protein MerT |
| 18828_plasmid_1 | *Phytobacter diazotrophicus* | PD-PT1a | 1 | merA | contig_1 | 26793 | 28475 | + | mercury(II) reductase | plus | STRESS | METAL | MERCURY | MERCURY | BLASTX | 561 | 561 | 100 | 93,05 | 561 | ACU65296.1 | mercury(II) reductase |
| 18828_plasmid_1 | *Phytobacter diazotrophicus* | PD-PT1a | 1 | merD | contig_1 | 28496 | 28858 | + | mercury resistance co-regulator M | plus | STRESS | METAL | MERCURY | MERCURY | BLASTX | 121 | 121 | 100 | 90,08 | 121 | AAC38221.1 | mercury resistance co-regulator MerD |
| 18828_plasmid_1 | *Phytobacter diazotrophicus* | PD-PT1a | 1 | merE | contig_1 | 28858 | 29091 | + | broad-spectrum mercury transpor | plus | STRESS | METAL | MERCURY | MERCURY | BLASTX | 78 | 78 | 100 | 96,15 | 78 | AAC38236.1 | broad-spectrum mercury transporter MerE |
| 18828_plasmid_1 | *Phytobacter diazotrophicus* | PD-PT1a | 1 | aac(6')-IIc | contig_1 | 41482 | 42060 | + | aminoglycoside N-acetyltransfera | core | AMR | AMR | AMINOGLYCOSIDE | GENTAMICIN/KANA | EXACTX | 193 | 193 | 100 | 100 | 193 | WP_012695484. | aminoglycoside N-acetyltransferase AAC(6')-IIc |
| 18828_plasmid_1 | *Phytobacter diazotrophicus* | PD-PT1a | 1 | aac(3)-IIg | contig_1 | 44148 | 44954 | + | aminoglycoside N-acetyltransfera | core | AMR | AMR | AMINOGLYCOSIDE | GENTAMICIN | EXACTX | 269 | 269 | 100 | 100 | 269 | WP_012695485. | aminoglycoside N-acetyltransferase AAC(3)-IIg |
| 18828_plasmid_1 | *Phytobacter diazotrophicus* | PD-PT1a | 1 | arr | contig_1 | 45085 | 45495 | + | NAD(+)--rifampin ADP-ribosyltran | core | AMR | AMR | RIFAMYCIN | RIFAMYCIN | EXACTX | 137 | 137 | 100 | 100 | 137 | WP_012695486. | NAD(+)--rifampin ADP-ribosyltransferase |
| 18828_plasmid_1 | *Phytobacter diazotrophicus* | PD-PT1a | 1 | ere(A) | contig_1 | 46379 | 47416 | + | EreA family erythromycin esteras | core | AMR | AMR | MACROLIDE | ERYTHROMYCIN | PARTIALX | 346 | 408 | 84,8 | 100 | 346 | WP_021566672. | EreA family erythromycin esterase |
| 18828_plasmid_1 | *Phytobacter diazotrophicus* | PD-PT1a | 1 | qacEdelta1 | contig_1 | 47602 | 47946 | + | quaternary ammonium compound | core | STRESS | BIOCIDE | QUATERNARY AMM | QUATERNARY AMM | ALLELEX | 115 | 115 | 100 | 100 | 115 | WP_000679427. | quaternary ammonium compound efflux SMR transporter QacE de |
| 18828_plasmid_1 | *Phytobacter diazotrophicus* | PD-PT1a | 1 | sul1 | contig_1 | 47943 | 48779 | + | sulfonamide-resistant dihydropter | core | AMR | AMR | SULFONAMIDE | SULFONAMIDE | EXACTX | 279 | 279 | 100 | 100 | 279 | WP_000259031. | sulfonamide-resistant dihydropteroate synthase Sul1 |
| 18828_plasmid_1 | *Phytobacter diazotrophicus* | PD-PT1a | 1 | qnrB4 | contig_1 | 57503 | 58144 | - | quinolone resistance pentapeptid | core | AMR | AMR | QUINOLONE | QUINOLONE | ALLELEX | 214 | 214 | 100 | 100 | 214 | WP_017900990. | quinolone resistance pentapeptide repeat protein QnrB4 |
| 18828_plasmid_1 | *Phytobacter diazotrophicus* | PD-PT1a | 1 | blaDHA-7 | contig_1 | 62271 | 63407 | - | extended-spectrum class C beta- | core | AMR | AMR | BETA-LACTAM | CEPHALOSPORIN | ALLELEX | 379 | 379 | 100 | 100 | 379 | WP_058648119. | extended-spectrum class C beta-lactamase DHA-7 |
| 18828_plasmid_1 | *Phytobacter diazotrophicus* | PD-PT1a | 1 | qacE | contig_1 | 64703 | 64987 | + | quaternary ammonium compound | core | STRESS | BIOCIDE | QUATERNARY AMM | QUATERNARY AMM | PARTIALX | 95 | 115 | 82,61 | 95,79 | 95 | WP_000679427. | quaternary ammonium compound efflux SMR transporter QacE de |
| 18828_plasmid_1 | *Phytobacter diazotrophicus* | PD-PT1a | 1 | sul1 | contig_1 | 64984 | 65820 | + | sulfonamide-resistant dihydropter | core | AMR | AMR | SULFONAMIDE | SULFONAMIDE | EXACTX | 279 | 279 | 100 | 100 | 279 | WP_000259031. | sulfonamide-resistant dihydropteroate synthase Sul1 |
| 18828_plasmid_1 | *Phytobacter diazotrophicus* | PD-PT1a | 1 | blaSHV-12 | contig_1 | 70814 | 71671 | - | extended-spectrum class A beta-l | core | AMR | AMR | BETA-LACTAM | CEFIDEROCOL/CEF | ALLELEX | 286 | 286 | 100 | 100 | 286 | WP_002904004. | extended-spectrum class A beta-lactamase SHV-12 |
| 19131_chromosome | *Phytobacter diazotrophicus* | PD-PT1 | | pcoS | S14906_KC:i:3824742 | 993 | 2390 | - | copper resistance membrane spa | plus | STRESS | METAL | COPPER | COPPER | BLASTX | 466 | 466 | 100 | 98,71 | 466 | CAA58530.1 | copper resistance membrane spanning protein PcoS |
| 19131_chromosome | *Phytobacter diazotrophicus* | PD-PT1 | | pcoR | S14906_KC:i:3824742 | 2390 | 3067 | - | copper response regulator transc | plus | STRESS | METAL | COPPER | COPPER | BLASTX | 226 | 226 | 100 | 99,56 | 226 | CAA58529.1 | copper response regulator transcription factor PcoR |
| 19131_chromosome | *Phytobacter diazotrophicus* | PD-PT1 | | pcoD | S14906_KC:i:3824742 | 3125 | 4051 | - | copper resistance inner membran | plus | STRESS | METAL | COPPER | COPPER | BLASTX | 309 | 309 | 100 | 99,68 | 309 | CAA58528.1 | copper resistance inner membrane protein PcoD |
| 19131_chromosome | *Phytobacter diazotrophicus* | PD-PT1 | | pcoC | S14906_KC:i:3824742 | 4059 | 4436 | - | copper resistance system metallo | plus | STRESS | METAL | COPPER | COPPER | EXACTX | 126 | 126 | 100 | 100 | 126 | CAA58527.1 | copper resistance system metallochaperone PcoC |
| 19131_chromosome | *Phytobacter diazotrophicus* | PD-PT1 | | pcoB | S14906_KC:i:3824742 | 4479 | 5366 | - | copper-binding protein PcoB | plus | STRESS | METAL | COPPER | COPPER | EXACTX | 296 | 296 | 100 | 100 | 296 | CAA58526.1 | copper-binding protein PcoB |
| 19131_chromosome | *Phytobacter diazotrophicus* | PD-PT1 | | pcoA | S14906_KC:i:3824742 | 5375 | 7189 | - | multicopper oxidase PcoA | plus | STRESS | METAL | COPPER | COPPER | EXACTX | 605 | 605 | 100 | 100 | 605 | CAA58525.1 | multicopper oxidase PcoA |
| 19131_chromosome | *Phytobacter diazotrophicus* | PD-PT1 | | silP | S14906_KC:i:3824742 | 9174 | 11642 | - | Ag(+)-translocating P-type ATPas | plus | STRESS | METAL | SILVER | SILVER | BLASTX | 823 | 824 | 100 | 98,3 | 824 | AAD11750.1 | Ag(+)-translocating P-type ATPase SilP |
| 19131_chromosome | *Phytobacter diazotrophicus* | PD-PT1 | | silA | S14906_KC:i:3824742 | 12270 | 15413 | - | Cu(+)/Ag(+) efflux RND transport | plus | STRESS | METAL | COPPER/SILVER | COPPER/SILVER | BLASTX | 1048 | 1048 | 100 | 99,33 | 1048 | AAD11749.1 | Cu(+)/Ag(+) efflux RND transporter permease subunit SilA |
| 19131_chromosome | *Phytobacter diazotrophicus* | PD-PT1 | | silB | S14906_KC:i:3824742 | 15427 | 16716 | - | Cu(+)/Ag(+) efflux RND transport | plus | STRESS | METAL | COPPER/SILVER | COPPER/SILVER | BLASTX | 430 | 430 | 100 | 96,28 | 430 | AAD11748.1 | Cu(+)/Ag(+) efflux RND transporter periplasmic adaptor subunit Si |
| 19131_chromosome | *Phytobacter diazotrophicus* | PD-PT1 | | silF | S14906_KC:i:3824742 | 16833 | 17183 | - | Cu(+)/Ag(+) efflux RND transport | plus | STRESS | METAL | COPPER/SILVER | COPPER/SILVER | BLASTX | 117 | 117 | 100 | 96,58 | 117 | KGL71342.1 | Cu(+)/Ag(+) efflux RND transporter periplasmic metallochaperone |
| 19131_chromosome | *Phytobacter diazotrophicus* | PD-PT1 | | silC | S14906_KC:i:3824742 | 17216 | 18598 | - | Cu(+)/Ag(+) efflux RND transport | plus | STRESS | METAL | COPPER/SILVER | COPPER/SILVER | BLASTX | 461 | 461 | 100 | 96,96 | 461 | SPD-PT96884.1 | Cu(+)/Ag(+) efflux RND transporter outer membrane channel SilC |
| 19131_chromosome | *Phytobacter diazotrophicus* | PD-PT1 | | silR | S14906_KC:i:3824742 | 18788 | 19465 | + | copper/silver response regulator | plus | STRESS | METAL | COPPER/SILVER | COPPER/SILVER | BLASTX | 226 | 226 | 100 | 97,79 | 226 | SPD-PT96883.1 | copper/silver response regulator transcription factor SilR |
| 19131_chromosome | *Phytobacter diazotrophicus* | PD-PT1 | | silS | S14906_KC:i:3824742 | 19461 | 20930 | + | copper/silver sensor histidine kina | plus | STRESS | METAL | COPPER/SILVER | COPPER/SILVER | BLASTX | 490 | 491 | 99,8 | 98,78 | 490 | SPD-PT96882.1 | copper/silver sensor histidine kinase SilS |
| 19131_chromosome | *Phytobacter diazotrophicus* | PD-PT1 | | arsC | S25527_KC:i:11598526 | 41372 | 41794 | + | glutaredoxin-dependent arsenate | plus | STRESS | METAL | ARSENIC | ARSENATE | BLASTX | 141 | 141 | 100 | 92,2 | 141 | BAA24824.1 | glutaredoxin-dependent arsenate reductase |
| 19131_chromosome | *Phytobacter diazotrophicus* | PD-PT1 | | fieF | S25799_KC:i:22853836 | 61242 | 62117 | + | CDF family cation-efflux transpor | plus | STRESS | METAL | NA | NA | BLASTX | 292 | 300 | 97,33 | 88,36 | 292 | BAE77395.1 | CDF family cation-efflux transporter FieF |
| 19131_chromosome | *Phytobacter diazotrophicus* | PD-PT1 | | oqxB | S26752_KC:i:2058085 | 3691 | 6840 | - | multidrug efflux RND transporter | core | AMR | AMR | PHENICOL/QUINOLO | PHENICOL/QUINOL | BLASTX | 1050 | 1050 | 100 | 97,05 | 1050 | WP_004174783. | multidrug efflux RND transporter permease subunit OqxB5 |
| 19131_chromosome | *Phytobacter diazotrophicus* | PD-PT1 | | oqxA | S26752_KC:i:2058085 | 6867 | 8039 | - | multidrug efflux RND transporter | core | AMR | AMR | PHENICOL/QUINOLO | PHENICOL/QUINOL | BLASTX | 391 | 391 | 100 | 90,54 | 391 | WP_002914189. | multidrug efflux RND transporter periplasmic adaptor subunit OqxA |
| 19131_plasmid_0 | *Phytobacter diazotrophicus* | PD-PT1 | 1 | qnrB4 | S14410_KC:i:2861046 | 8774 | 9415 | - | quinolone resistance pentapeptid | core | AMR | AMR | QUINOLONE | QUINOLONE | ALLELEX | 214 | 214 | 100 | 100 | 214 | WP_017900990. | quinolone resistance pentapeptide repeat protein QnrB4 |
| 19131_plasmid_0 | *Phytobacter diazotrophicus* | PD-PT1 | 1 | blaDHA-7 | S14410_KC:i:2861046 | 13542 | 14678 | - | extended-spectrum class C beta- | core | AMR | AMR | BETA-LACTAM | CEPHALOSPORIN | ALLELEX | 379 | 379 | 100 | 100 | 379 | WP_058648119. | extended-spectrum class C beta-lactamase DHA-7 |
| 19131_plasmid_0 | *Phytobacter diazotrophicus* | PD-PT1 | 1 | qacE | S19350_KC:i:385980 | 2 | 274 | + | quaternary ammonium compound | core | STRESS | BIOCIDE | QUATERNARY AMM | QUATERNARY AMM | PARTIAL_CO | 91 | 115 | 79,13 | 100 | 91 | WP_000679427. | quaternary ammonium compound efflux SMR transporter QacE de |
| 19131_plasmid_0 | *Phytobacter diazotrophicus* | PD-PT1 | 1 | sul1 | S19350_KC:i:385980 | 271 | 1107 | + | sulfonamide-resistant dihydropter | core | AMR | AMR | SULFONAMIDE | SULFONAMIDE | EXACTX | 279 | 279 | 100 | 100 | 279 | WP_000259031. | sulfonamide-resistant dihydropteroate synthase Sul1 |
| 19131_plasmid_0 | *Phytobacter diazotrophicus* | PD-PT1 | 1 | blaSHV-12 | S20029_KC:i:868724 | 150 | 1007 | + | extended-spectrum class A beta-l | core | AMR | AMR | BETA-LACTAM | CEFIDEROCOL/CEF | ALLELEX | 286 | 286 | 100 | 100 | 286 | WP_002904004. | extended-spectrum class A beta-lactamase SHV-12 |
| 19131_plasmid_0 | *Phytobacter diazotrophicus* | PD-PT1 | 1 | aac(6')-IIc | S25997_KC:i:1527724 | 1992 | 2570 | + | aminoglycoside N-acetyltransfera | core | AMR | AMR | AMINOGLYCOSIDE | GENTAMICIN/KANA | EXACTX | 193 | 193 | 100 | 100 | 193 | WP_012695484. | aminoglycoside N-acetyltransferase AAC(6')-IIc |
| 19131_plasmid_0 | *Phytobacter diazotrophicus* | PD-PT1 | 1 | aac(3)-IIg | S25997_KC:i:1527724 | 4658 | 5464 | + | aminoglycoside N-acetyltransfera | core | AMR | AMR | AMINOGLYCOSIDE | GENTAMICIN | EXACTX | 269 | 269 | 100 | 100 | 269 | WP_012695485. | aminoglycoside N-acetyltransferase AAC(3)-IIg |
| 19131_plasmid_0 | *Phytobacter diazotrophicus* | PD-PT1 | 1 | arr | S25997_KC:i:1527724 | 5595 | 6005 | + | NAD(+)--rifampin ADP-ribosyltran | core | AMR | AMR | RIFAMYCIN | RIFAMYCIN | EXACTX | 137 | 137 | 100 | 100 | 137 | WP_012695486. | NAD(+)--rifampin ADP-ribosyltransferase |
| 19131_plasmid_0 | *Phytobacter diazotrophicus* | PD-PT1 | 1 | ere(A) | S25997_KC:i:1527724 | 6889 | 7926 | + | EreA family erythromycin esteras | core | AMR | AMR | MACROLIDE | ERYTHROMYCIN | PARTIALX | 346 | 408 | 84,8 | 100 | 346 | WP_021566672. | EreA family erythromycin esterase |
| 19131_plasmid_0 | *Phytobacter diazotrophicus* | PD-PT1 | 1 | blaTEM-1 | S26033_KC:i:4319381 | 7947 | 8804 | + | broad-spectrum class A beta-lacta | core | AMR | AMR | BETA-LACTAM | BETA-LACTAM | ALLELEX | 286 | 286 | 100 | 100 | 286 | WP_000027057. | broad-spectrum class A beta-lactamase TEM-1 |
| 19131_plasmid_0 | *Phytobacter diazotrophicus* | PD-PT1 | 1 | merR | S26033_KC:i:4319381 | 15403 | 15828 | - | mercury resistance transcriptiona | plus | STRESS | METAL | MERCURY | MERCURY | BLASTX | 142 | 144 | 98,61 | 92,96 | 142 | CAA77320.1 | mercury resistance transcriptional regulator MerR |
| 19131_plasmid_0 | *Phytobacter diazotrophicus* | PD-PT1 | 1 | merT | S26033_KC:i:4319381 | 15918 | 16262 | + | mercuric transport protein MerT | plus | STRESS | METAL | MERCURY | MERCURY | BLASTX | 115 | 116 | 99,14 | 99,13 | 115 | CAA70196.1 | mercuric transport protein MerT |
| 19131_plasmid_0 | *Phytobacter diazotrophicus* | PD-PT1 | 1 | merA | S26033_KC:i:4319381 | 17048 | 18730 | + | mercury(II) reductase | plus | STRESS | METAL | MERCURY | MERCURY | BLASTX | 561 | 561 | 100 | 93,05 | 561 | ACU65296.1 | mercury(II) reductase |
| 19131_plasmid_0 | *Phytobacter diazotrophicus* | PD-PT1 | 1 | merD | S26033_KC:i:4319381 | 18751 | 19113 | + | mercury resistance co-regulator M | plus | STRESS | METAL | MERCURY | MERCURY | BLASTX | 121 | 121 | 100 | 90,08 | 121 | AAC38221.1 | mercury resistance co-regulator MerD |
| 19131_plasmid_0 | *Phytobacter diazotrophicus* | PD-PT1 | 1 | merE | S26033_KC:i:4319381 | 19113 | 19346 | + | broad-spectrum mercury transpor | plus | STRESS | METAL | MERCURY | MERCURY | BLASTX | 78 | 78 | 100 | 96,15 | 78 | AAC38236.1 | broad-spectrum mercury transporter MerE |
| 19278_chromome | *Phytobacter ursingii* | Pu-PT4a | | fieF | contig_1 | 609753 | 610625 | + | CDF family cation-efflux transpor | plus | STRESS | METAL | NA | NA | BLASTX | 291 | 300 | 97 | 87,97 | 291 | BAB89353.1 | CDF family cation-efflux transporter FieF |
| 19278_chromome | *Phytobacter ursingii* | Pu-PT4a | | aph(3')-Ia | contig_1 | 1894606 | 1895418 | + | aminoglycoside O-phosphotransf | core | AMR | AMR | AMINOGLYCOSIDE | KANAMYCIN | BLASTX | 271 | 271 | 100 | 99,63 | 271 | WP_012695470. | aminoglycoside O-phosphotransferase APH(3')-Ia |
| 19278_chromome | *Phytobacter ursingii* | Pu-PT4a | | clpK | contig_1 | 1903138 | 1905924 | - | heat shock survival AAA family AT | plus | STRESS | HEAT | NA | NA | BLASTX | 929 | 949 | 97,89 | 99,25 | 929 | ASF80763.1 | heat shock survival AAA family ATPase ClpK |

| | | | | | | | | | | | | | | | | | | | | | | |
|---|---|---|---|---|---|---|---|---|---|---|---|---|---|---|---|---|---|---|---|---|---|---|
| 19278_chromome | *Phytobacter ursingii* | Pu-PT4a | | hsp20 | contig_1 | 1906033 | 1906599 | - | small heat shock protein sHSP20 | plus | STRESS | HEAT | NA | NA | EXACTX | 189 | 189 | 100 | 100 | 189 | CDY80020.1 | small heat shock protein sHSP20 |
| 19278_chromome | *Phytobacter ursingii* | Pu-PT4a | | arsR | contig_1 | 3074716 | 3075066 | + | As(III)-sensing metalloregulatory | plus | STRESS | METAL | ARSENIC | ARSENIC | EXACTX | 117 | 117 | 100 | 100 | 117 | AAB09624.1 | As(III)-sensing metalloregulatory transcriptional repressor ArsR |
| 19278_chromome | *Phytobacter ursingii* | Pu-PT4a | | arsD | contig_1 | 3075117 | 3075476 | + | arsenite efflux transporter metallo | plus | STRESS | METAL | ARSENIC | ARSENITE | BLASTX | 120 | 120 | 100 | 98,33 | 120 | AAB09625.1 | arsenite efflux transporter metallochaperone ArsD |
| 19278_chromome | *Phytobacter ursingii* | Pu-PT4a | | arsA | contig_1 | 3075497 | 3077245 | + | arsenite efflux transporter ATPase | plus | STRESS | METAL | ARSENIC | ARSENITE | BLASTX | 583 | 583 | 100 | 99,14 | 583 | AAB09626.1 | arsenite efflux transporter ATPase subunit ArsA |
| 19278_chromome | *Phytobacter ursingii* | Pu-PT4a | | arsB | contig_1 | 3077297 | 3078583 | + | arsenite efflux transporter membr | plus | STRESS | METAL | ARSENIC | ARSENITE | BLASTX | 429 | 429 | 100 | 98,37 | 429 | BAA24823.1 | arsenite efflux transporter membrane subunit ArsB |
| 19278_chromome | *Phytobacter ursingii* | Pu-PT4a | | arsC | contig_1 | 3078599 | 3079021 | + | glutaredoxin-dependent arsenate | plus | STRESS | METAL | ARSENIC | ARSENATE | BLASTX | 141 | 141 | 100 | 99,29 | 141 | AAB09628.1 | glutaredoxin-dependent arsenate reductase |
| 19278_chromome | *Phytobacter ursingii* | Pu-PT4a | | aph(3')-Ia | contig_1 | 3379913 | 3380725 | - | aminoglycoside O-phosphotransf | core | AMR | AMR | AMINOGLYCOSIDE | KANAMYCIN | EXACTX | 271 | 271 | 100 | 100 | 271 | WP_012695470. | aminoglycoside O-phosphotransferase APH(3')-Ia |
| 19278_chromome | *Phytobacter ursingii* | Pu-PT4a | | arsC | contig_1 | 3473165 | 3473587 | - | glutaredoxin-dependent arsenate | plus | STRESS | METAL | ARSENIC | ARSENATE | BLASTX | 141 | 141 | 100 | 99,29 | 141 | AAB09628.1 | glutaredoxin-dependent arsenate reductase |
| 19278_chromome | *Phytobacter ursingii* | Pu-PT4a | | arsB | contig_1 | 3473603 | 3474889 | - | arsenite efflux transporter membr | plus | STRESS | METAL | ARSENIC | ARSENITE | BLASTX | 429 | 429 | 100 | 98,37 | 429 | BAA24823.1 | arsenite efflux transporter membrane subunit ArsB |
| 19278_chromome | *Phytobacter ursingii* | Pu-PT4a | | arsA | contig_1 | 3474941 | 3476689 | - | arsenite efflux transporter ATPase | plus | STRESS | METAL | ARSENIC | ARSENITE | BLASTX | 583 | 583 | 100 | 99,14 | 583 | AAB09626.1 | arsenite efflux transporter ATPase subunit ArsA |
| 19278_chromome | *Phytobacter ursingii* | Pu-PT4a | | arsD | contig_1 | 3476710 | 3477069 | - | arsenite efflux transporter metallo | plus | STRESS | METAL | ARSENIC | ARSENITE | BLASTX | 120 | 120 | 100 | 98,33 | 120 | AAB09625.1 | arsenite efflux transporter metallochaperone ArsD |
| 19278_chromome | *Phytobacter ursingii* | Pu-PT4a | | arsR | contig_1 | 3477120 | 3477470 | - | As(III)-sensing metalloregulatory | plus | STRESS | METAL | ARSENIC | ARSENIC | EXACTX | 117 | 117 | 100 | 100 | 117 | AAB09624.1 | As(III)-sensing metalloregulatory transcriptional repressor ArsR |
| 19278_chromome | *Phytobacter ursingii* | Pu-PT4a | | aph(3')-Ia | contig_1 | 3974907 | 3975719 | + | aminoglycoside O-phosphotransf | core | AMR | AMR | AMINOGLYCOSIDE | KANAMYCIN | EXACTX | 271 | 271 | 100 | 100 | 271 | WP_012695470. | aminoglycoside O-phosphotransferase APH(3')-Ia |
| 19278_plasmid_1 | *Phytobacter ursingii* | Pu-PT4a | 4 | aph(3')-Ia | contig_2 | 1754 | 2566 | - | aminoglycoside O-phosphotransf | core | AMR | AMR | AMINOGLYCOSIDE | KANAMYCIN | BLASTX | 271 | 271 | 100 | 99,63 | 271 | WP_012695470. | aminoglycoside O-phosphotransferase APH(3')-Ia |
| 19278_plasmid_1 | *Phytobacter ursingii* | Pu-PT4a | 4 | pcoS | contig_2 | 7178 | 8575 | - | copper resistance membrane spa | plus | STRESS | METAL | COPPER | COPPER | BLASTX | 466 | 466 | 100 | 98,71 | 466 | CAA58530.1 | copper resistance membrane spanning protein PcoS |
| 19278_plasmid_1 | *Phytobacter ursingii* | Pu-PT4a | 4 | pcoR | contig_2 | 8575 | 9252 | - | copper response regulator transc | plus | STRESS | METAL | COPPER | COPPER | EXACTX | 226 | 226 | 100 | 100 | 226 | CAA58529.1 | copper response regulator transcription factor PcoR |
| 19278_plasmid_1 | *Phytobacter ursingii* | Pu-PT4a | 4 | pcoD | contig_2 | 9310 | 10236 | - | copper resistance inner membran | plus | STRESS | METAL | COPPER | COPPER | EXACTX | 309 | 309 | 100 | 100 | 309 | CAA58528.1 | copper resistance inner membrane protein PcoD |
| 19278_plasmid_1 | *Phytobacter ursingii* | Pu-PT4a | 4 | pcoC | contig_2 | 10244 | 10621 | - | copper resistance system metallo | plus | STRESS | METAL | COPPER | COPPER | EXACTX | 126 | 126 | 100 | 100 | 126 | CAA58527.1 | copper resistance system metallochaperone PcoC |
| 19278_plasmid_1 | *Phytobacter ursingii* | Pu-PT4a | 4 | pcoB | contig_2 | 10664 | 11551 | - | copper-binding protein PcoB | plus | STRESS | METAL | COPPER | COPPER | BLASTX | 296 | 296 | 100 | 99,66 | 296 | CAA58526.1 | copper-binding protein PcoB |
| 19278_plasmid_1 | *Phytobacter ursingii* | Pu-PT4a | 4 | pcoA | contig_2 | 11560 | 13374 | - | multicopper oxidase PcoA | plus | STRESS | METAL | COPPER | COPPER | EXACTX | 605 | 605 | 100 | 100 | 605 | CAA58525.1 | multicopper oxidase PcoA |
| 19278_plasmid_1 | *Phytobacter ursingii* | Pu-PT4a | 4 | silP | contig_2 | 15359 | 17827 | - | Ag(+)-translocating P-type ATPas | plus | STRESS | METAL | SILVER | SILVER | BLASTX | 823 | 824 | 100 | 98,54 | 824 | AAD11750.1 | Ag(+)-translocating P-type ATPase SilP |
| 19278_plasmid_1 | *Phytobacter ursingii* | Pu-PT4a | 4 | silA | contig_2 | 18455 | 21598 | - | Cu(+)/Ag(+) efflux RND transport | plus | STRESS | METAL | COPPER/SILVER | COPPER/SILVER | BLASTX | 1048 | 1048 | 100 | 99,14 | 1048 | AAD11749.1 | Cu(+)/Ag(+) efflux RND transporter permease subunit SilA |
| 19278_plasmid_1 | *Phytobacter ursingii* | Pu-PT4a | 4 | silB | contig_2 | 21612 | 22901 | - | Cu(+)/Ag(+) efflux RND transport | plus | STRESS | METAL | COPPER/SILVER | COPPER/SILVER | BLASTX | 430 | 430 | 100 | 96,05 | 430 | AAD11748.1 | Cu(+)/Ag(+) efflux RND transporter periplasmic adaptor subunit Si |
| 19278_plasmid_1 | *Phytobacter ursingii* | Pu-PT4a | 4 | silF | contig_2 | 23018 | 23368 | - | Cu(+)/Ag(+) efflux RND transport | plus | STRESS | METAL | COPPER/SILVER | COPPER/SILVER | BLASTX | 117 | 117 | 100 | 96,58 | 117 | KGL71342.1 | Cu(+)/Ag(+) efflux RND transporter periplasmic metallochaperone |
| 19278_plasmid_1 | *Phytobacter ursingii* | Pu-PT4a | 4 | silC | contig_2 | 23401 | 24783 | - | Cu(+)/Ag(+) efflux RND transport | plus | STRESS | METAL | COPPER/SILVER | COPPER/SILVER | BLASTX | 461 | 461 | 100 | 96,96 | 461 | SPD-PT96884.1 | Cu(+)/Ag(+) efflux RND transporter outer membrane channel SilC |
| 19278_plasmid_1 | *Phytobacter ursingii* | Pu-PT4a | 4 | silR | contig_2 | 24972 | 25649 | + | copper/silver response regulator | plus | STRESS | METAL | COPPER/SILVER | COPPER/SILVER | BLASTX | 226 | 226 | 100 | 97,79 | 226 | SPD-PT96883.1 | copper/silver response regulator transcription factor SilR |
| 19278_plasmid_1 | *Phytobacter ursingii* | Pu-PT4a | 4 | silS | contig_2 | 25645 | 27099 | + | copper/silver sensor histidine kina | plus | STRESS | METAL | COPPER/SILVER | COPPER/SILVER | BLASTX | 485 | 491 | 98,78 | 98,14 | 485 | SPD-PT96882.1 | copper/silver sensor histidine kinase SilS |
| 19278_plasmid_1 | *Phytobacter ursingii* | Pu-PT4a | 4 | merR | contig_2 | 69974 | 70399 | - | mercury resistance transcriptiona | plus | STRESS | METAL | MERCURY | MERCURY | BLASTX | 142 | 144 | 98,61 | 92,96 | 142 | CAA77320.1 | mercury resistance transcriptional regulator MerR |
| 19278_plasmid_1 | *Phytobacter ursingii* | Pu-PT4a | 4 | merT | contig_2 | 70489 | 70833 | + | mercuric transport protein MerT | plus | STRESS | METAL | MERCURY | MERCURY | BLASTX | 115 | 116 | 99,14 | 99,13 | 115 | CAA70196.1 | mercuric transport protein MerT |
| 19278_plasmid_1 | *Phytobacter ursingii* | Pu-PT4a | 4 | merA | contig_2 | 71619 | 73301 | + | mercury(II) reductase | plus | STRESS | METAL | MERCURY | MERCURY | BLASTX | 561 | 561 | 100 | 93,23 | 561 | ACU65296.1 | mercury(II) reductase |
| 19278_plasmid_1 | *Phytobacter ursingii* | Pu-PT4a | 4 | merD | contig_2 | 73322 | 73684 | + | mercury resistance co-regulator M | plus | STRESS | METAL | MERCURY | MERCURY | BLASTX | 121 | 121 | 100 | 90,08 | 121 | AAC38221.1 | mercury resistance co-regulator MerD |
| 19278_plasmid_1 | *Phytobacter ursingii* | Pu-PT4a | 4 | merE | contig_2 | 73684 | 73917 | + | broad-spectrum mercury transpor | plus | STRESS | METAL | MERCURY | MERCURY | BLASTX | 78 | 78 | 100 | 96,15 | 78 | AAC38236.1 | broad-spectrum mercury transporter MerE |
| 19278_plasmid_1 | *Phytobacter ursingii* | Pu-PT4a | 4 | ant(2'')-Ia | contig_2 | 112577 | 113107 | + | aminoglycoside nucleotidyltransfe | core | AMR | AMR | AMINOGLYCOSIDE | GENTAMICIN/KANA | EXACTX | 177 | 177 | 100 | 100 | 177 | WP_000381802. | aminoglycoside nucleotidyltransferase ANT(2'')-Ia |
| 19278_plasmid_1 | *Phytobacter ursingii* | Pu-PT4a | 4 | aadA2 | contig_2 | 113168 | 113956 | + | ANT(3'')-Ia family aminoglycoside | core | AMR | AMR | AMINOGLYCOSIDE | STREPTOMYCIN | EXACTX | 263 | 263 | 100 | 100 | 263 | WP_001261740. | ANT(3'')-Ia family aminoglycoside nucleotidyltransferase AadA2 |
| 19278_plasmid_1 | *Phytobacter ursingii* | Pu-PT4a | 4 | qacEdelta1 | contig_2 | 114123 | 114467 | + | quaternary ammonium compound | core | STRESS | BIOCIDE | QUATERNARY AMM | QUATERNARY AMM | ALLELEX | 115 | 115 | 100 | 100 | 115 | WP_000679427. | quaternary ammonium compound efflux SMR transporter QacE de |
| 19278_plasmid_1 | *Phytobacter ursingii* | Pu-PT4a | 4 | sul1 | contig_2 | 114464 | 115300 | + | sulfonamide-resistant dihydropter | core | AMR | AMR | SULFONAMIDE | SULFONAMIDE | EXACTX | 279 | 279 | 100 | 100 | 279 | WP_000259031. | sulfonamide-resistant dihydropteroate synthase Sul1 |
| 19278_plasmid_1 | *Phytobacter ursingii* | Pu-PT4a | 4 | qnrA1 | contig_2 | 117518 | 118171 | + | quinolone resistance pentapeptid | core | AMR | AMR | QUINOLONE | QUINOLONE | ALLELEX | 218 | 218 | 100 | 100 | 218 | WP_012579084. | quinolone resistance pentapeptide repeat protein QnrA1 |
| 19278_plasmid_1 | *Phytobacter ursingii* | Pu-PT4a | 4 | qacE | contig_2 | 119545 | 119829 | + | quaternary ammonium compound | core | STRESS | BIOCIDE | QUATERNARY AMM | QUATERNARY AMM | PARTIALX | 95 | 115 | 82,61 | 95,79 | 95 | WP_000679427. | quaternary ammonium compound efflux SMR transporter QacE de |
| 19278_plasmid_1 | *Phytobacter ursingii* | Pu-PT4a | 4 | sul1 | contig_2 | 119826 | 120662 | + | sulfonamide-resistant dihydropter | core | AMR | AMR | SULFONAMIDE | SULFONAMIDE | EXACTX | 279 | 279 | 100 | 100 | 279 | WP_000259031. | sulfonamide-resistant dihydropteroate synthase Sul1 |
| 19278_plasmid_1 | *Phytobacter ursingii* | Pu-PT4a | 4 | merR | contig_2 | 133039 | 133464 | - | mercury resistance transcriptiona | plus | STRESS | METAL | MERCURY | MERCURY | BLASTX | 142 | 144 | 98,61 | 92,96 | 142 | CAA77320.1 | mercury resistance transcriptional regulator MerR |
| 19278_plasmid_1 | *Phytobacter ursingii* | Pu-PT4a | 4 | merT | contig_2 | 133554 | 133898 | + | mercuric transport protein MerT | plus | STRESS | METAL | MERCURY | MERCURY | BLASTX | 115 | 116 | 99,14 | 99,13 | 115 | CAA70196.1 | mercuric transport protein MerT |
| 19278_plasmid_1 | *Phytobacter ursingii* | Pu-PT4a | 4 | merA | contig_2 | 134684 | 136366 | + | mercury(II) reductase | plus | STRESS | METAL | MERCURY | MERCURY | BLASTX | 561 | 561 | 100 | 93,23 | 561 | ACU65296.1 | mercury(II) reductase |
| 19278_plasmid_1 | *Phytobacter ursingii* | Pu-PT4a | 4 | merD | contig_2 | 136387 | 136749 | + | mercury resistance co-regulator M | plus | STRESS | METAL | MERCURY | MERCURY | BLASTX | 121 | 121 | 100 | 90,08 | 121 | AAC38221.1 | mercury resistance co-regulator MerD |
| 19278_plasmid_1 | *Phytobacter ursingii* | Pu-PT4a | 4 | merE | contig_2 | 136749 | 136982 | + | broad-spectrum mercury transpor | plus | STRESS | METAL | MERCURY | MERCURY | BLASTX | 78 | 78 | 100 | 96,15 | 78 | AAC38236.1 | broad-spectrum mercury transporter MerE |
| 19278_plasmid_1 | *Phytobacter ursingii* | Pu-PT4a | 4 | aph(3')-Ia | contig_2 | 186212 | 187024 | - | aminoglycoside O-phosphotransf | core | AMR | AMR | AMINOGLYCOSIDE | KANAMYCIN | BLASTX | 271 | 271 | 100 | 99,63 | 271 | WP_012695470. | aminoglycoside O-phosphotransferase APH(3')-Ia |
| 19278_plasmid_1 | *Phytobacter ursingii* | Pu-PT4a | 4 | pcoS | contig_2 | 191636 | 193033 | - | copper resistance membrane spa | plus | STRESS | METAL | COPPER | COPPER | BLASTX | 466 | 466 | 100 | 98,71 | 466 | CAA58530.1 | copper resistance membrane spanning protein PcoS |
| 19278_plasmid_1 | *Phytobacter ursingii* | Pu-PT4a | 4 | pcoR | contig_2 | 193033 | 193710 | - | copper response regulator transc | plus | STRESS | METAL | COPPER | COPPER | EXACTX | 226 | 226 | 100 | 100 | 226 | CAA58529.1 | copper response regulator transcription factor PcoR |
| 19278_plasmid_1 | *Phytobacter ursingii* | Pu-PT4a | 4 | pcoD | contig_2 | 193768 | 194694 | - | copper resistance inner membran | plus | STRESS | METAL | COPPER | COPPER | EXACTX | 309 | 309 | 100 | 100 | 309 | CAA58528.1 | copper resistance inner membrane protein PcoD |
| 19278_plasmid_1 | *Phytobacter ursingii* | Pu-PT4a | 4 | pcoC | contig_2 | 194702 | 195079 | - | copper resistance system metallo | plus | STRESS | METAL | COPPER | COPPER | EXACTX | 126 | 126 | 100 | 100 | 126 | CAA58527.1 | copper resistance system metallochaperone PcoC |
| 19278_plasmid_1 | *Phytobacter ursingii* | Pu-PT4a | 4 | pcoB | contig_2 | 195122 | 196009 | - | copper-binding protein PcoB | plus | STRESS | METAL | COPPER | COPPER | BLASTX | 296 | 296 | 100 | 99,66 | 296 | CAA58526.1 | copper-binding protein PcoB |
| 19278_plasmid_1 | *Phytobacter ursingii* | Pu-PT4a | 4 | pcoA | contig_2 | 196018 | 197832 | - | multicopper oxidase PcoA | plus | STRESS | METAL | COPPER | COPPER | EXACTX | 605 | 605 | 100 | 100 | 605 | CAA58525.1 | multicopper oxidase PcoA |
| 19278_plasmid_1 | *Phytobacter ursingii* | Pu-PT4a | 4 | silP | contig_2 | 199817 | 202285 | - | Ag(+)-translocating P-type ATPas | plus | STRESS | METAL | SILVER | SILVER | BLASTX | 823 | 824 | 100 | 98,54 | 824 | AAD11750.1 | Ag(+)-translocating P-type ATPase SilP |
| 19278_plasmid_1 | *Phytobacter ursingii* | Pu-PT4a | 4 | silA | contig_2 | 202913 | 206056 | - | Cu(+)/Ag(+) efflux RND transport | plus | STRESS | METAL | COPPER/SILVER | COPPER/SILVER | BLASTX | 1048 | 1048 | 100 | 99,14 | 1048 | AAD11749.1 | Cu(+)/Ag(+) efflux RND transporter permease subunit SilA |
| 19278_plasmid_1 | *Phytobacter ursingii* | Pu-PT4a | 4 | silB | contig_2 | 206070 | 207359 | - | Cu(+)/Ag(+) efflux RND transport | plus | STRESS | METAL | COPPER/SILVER | COPPER/SILVER | BLASTX | 430 | 430 | 100 | 96,05 | 430 | AAD11748.1 | Cu(+)/Ag(+) efflux RND transporter periplasmic adaptor subunit Si |
| 19278_plasmid_1 | *Phytobacter ursingii* | Pu-PT4a | 4 | silF | contig_2 | 207476 | 207826 | - | Cu(+)/Ag(+) efflux RND transport | plus | STRESS | METAL | COPPER/SILVER | COPPER/SILVER | BLASTX | 117 | 117 | 100 | 96,58 | 117 | KGL71342.1 | Cu(+)/Ag(+) efflux RND transporter periplasmic metallochaperone |
| 19278_plasmid_1 | *Phytobacter ursingii* | Pu-PT4a | 4 | silC | contig_2 | 207859 | 209241 | - | Cu(+)/Ag(+) efflux RND transport | plus | STRESS | METAL | COPPER/SILVER | COPPER/SILVER | BLASTX | 461 | 461 | 100 | 96,96 | 461 | SPD-PT96884.1 | Cu(+)/Ag(+) efflux RND transporter outer membrane channel SilC |
| 19278_plasmid_1 | *Phytobacter ursingii* | Pu-PT4a | 4 | silR | contig_2 | 209430 | 210107 | + | copper/silver response regulator | plus | STRESS | METAL | COPPER/SILVER | COPPER/SILVER | BLASTX | 226 | 226 | 100 | 97,79 | 226 | SPD-PT96883.1 | copper/silver response regulator transcription factor SilR |
| 19278_plasmid_1 | *Phytobacter ursingii* | Pu-PT4a | 4 | silS | contig_2 | 210103 | 211557 | + | copper/silver sensor histidine kina | plus | STRESS | METAL | COPPER/SILVER | COPPER/SILVER | BLASTX | 485 | 491 | 98,78 | 98,14 | 485 | SPD-PT96882.1 | copper/silver sensor histidine kinase SilS |
| 19278_plasmid_2 | *Phytobacter ursingii* | Pu-PT4a | 4 | aph(3')-Ia | contig_3 | 6849 | 7661 | - | aminoglycoside O-phosphotransf | core | AMR | AMR | AMINOGLYCOSIDE | KANAMYCIN | BLASTX | 271 | 271 | 100 | 99,63 | 271 | WP_012695470. | aminoglycoside O-phosphotransferase APH(3')-Ia |
| 19278_plasmid_2 | *Phytobacter ursingii* | Pu-PT4a | 4 | pcoS | contig_3 | 12273 | 13670 | - | copper resistance membrane spa | plus | STRESS | METAL | COPPER | COPPER | BLASTX | 466 | 466 | 100 | 98,71 | 466 | CAA58530.1 | copper resistance membrane spanning protein PcoS |
| 19278_plasmid_2 | *Phytobacter ursingii* | Pu-PT4a | 4 | pcoR | contig_3 | 13670 | 14347 | - | copper response regulator transc | plus | STRESS | METAL | COPPER | COPPER | EXACTX | 226 | 226 | 100 | 100 | 226 | CAA58529.1 | copper response regulator transcription factor PcoR |
| 19278_plasmid_2 | *Phytobacter ursingii* | Pu-PT4a | 4 | pcoD | contig_3 | 14405 | 15331 | - | copper resistance inner membran | plus | STRESS | METAL | COPPER | COPPER | EXACTX | 309 | 309 | 100 | 100 | 309 | CAA58528.1 | copper resistance inner membrane protein PcoD |
| 19278_plasmid_2 | *Phytobacter ursingii* | Pu-PT4a | 4 | pcoC | contig_3 | 15339 | 15716 | - | copper resistance system metallo | plus | STRESS | METAL | COPPER | COPPER | EXACTX | 126 | 126 | 100 | 100 | 126 | CAA58527.1 | copper resistance system metallochaperone PcoC |
| 19278_plasmid_2 | *Phytobacter ursingii* | Pu-PT4a | 4 | pcoB | contig_3 | 15759 | 16646 | - | copper-binding protein PcoB | plus | STRESS | METAL | COPPER | COPPER | BLASTX | 296 | 296 | 100 | 99,66 | 296 | CAA58526.1 | copper-binding protein PcoB |
| 19278_plasmid_2 | *Phytobacter ursingii* | Pu-PT4a | 4 | pcoA | contig_3 | 17389 | 18468 | - | multicopper oxidase PcoA | plus | STRESS | METAL | COPPER | COPPER | PARTIALX | 360 | 605 | 59,5 | 99,44 | 360 | CAA58525.1 | multicopper oxidase PcoA |
| 19278_plasmid_2 | *Phytobacter ursingii* | Pu-PT4a | 4 | silP | contig_3 | 20453 | 22921 | - | Ag(+)-translocating P-type ATPas | plus | STRESS | METAL | SILVER | SILVER | BLASTX | 823 | 824 | 100 | 98,54 | 824 | AAD11750.1 | Ag(+)-translocating P-type ATPase SilP |
| 19278_plasmid_2 | *Phytobacter ursingii* | Pu-PT4a | 4 | silA | contig_3 | 23549 | 26692 | - | Cu(+)/Ag(+) efflux RND transport | plus | STRESS | METAL | COPPER/SILVER | COPPER/SILVER | BLASTX | 1048 | 1048 | 100 | 99,14 | 1048 | AAD11749.1 | Cu(+)/Ag(+) efflux RND transporter permease subunit SilA |
| 19278_plasmid_2 | *Phytobacter ursingii* | Pu-PT4a | 4 | silB | contig_3 | 26706 | 27995 | - | Cu(+)/Ag(+) efflux RND transport | plus | STRESS | METAL | COPPER/SILVER | COPPER/SILVER | BLASTX | 430 | 430 | 100 | 96,05 | 430 | AAD11748.1 | Cu(+)/Ag(+) efflux RND transporter periplasmic adaptor subunit Si |
| 19278_plasmid_2 | *Phytobacter ursingii* | Pu-PT4a | 4 | silF | contig_3 | 28112 | 28462 | - | Cu(+)/Ag(+) efflux RND transport | plus | STRESS | METAL | COPPER/SILVER | COPPER/SILVER | BLASTX | 117 | 117 | 100 | 96,58 | 117 | KGL71342.1 | Cu(+)/Ag(+) efflux RND transporter periplasmic metallochaperone |
| 19278_plasmid_2 | *Phytobacter ursingii* | Pu-PT4a | 4 | silC | contig_3 | 28495 | 29877 | - | Cu(+)/Ag(+) efflux RND transport | plus | STRESS | METAL | COPPER/SILVER | COPPER/SILVER | BLASTX | 461 | 461 | 100 | 96,96 | 461 | SPD-PT96884.1 | Cu(+)/Ag(+) efflux RND transporter outer membrane channel SilC |
| 19278_plasmid_2 | *Phytobacter ursingii* | Pu-PT4a | 4 | silR | contig_3 | 30066 | 30743 | + | copper/silver response regulator | plus | STRESS | METAL | COPPER/SILVER | COPPER/SILVER | BLASTX | 226 | 226 | 100 | 97,79 | 226 | SPD-PT96883.1 | copper/silver response regulator transcription factor SilR |
| 19278_plasmid_2 | *Phytobacter ursingii* | Pu-PT4a | 4 | silS | contig_3 | 30739 | 32193 | + | copper/silver sensor histidine kina | plus | STRESS | METAL | COPPER/SILVER | COPPER/SILVER | BLASTX | 485 | 491 | 98,78 | 98,14 | 485 | SPD-PT96882.1 | copper/silver sensor histidine kinase SilS |
| 19278_plasmid_2 | *Phytobacter ursingii* | Pu-PT4a | 4 | merR | contig_3 | 75067 | 75492 | - | mercury resistance transcriptiona | plus | STRESS | METAL | MERCURY | MERCURY | BLASTX | 142 | 144 | 98,61 | 92,96 | 142 | CAA77320.1 | mercury resistance transcriptional regulator MerR |
| 19278_plasmid_2 | *Phytobacter ursingii* | Pu-PT4a | 4 | merT | contig_3 | 75582 | 75926 | + | mercuric transport protein MerT | plus | STRESS | METAL | MERCURY | MERCURY | BLASTX | 115 | 116 | 99,14 | 99,13 | 115 | CAA70196.1 | mercuric transport protein MerT |
| 19278_plasmid_2 | *Phytobacter ursingii* | Pu-PT4a | 4 | merA | contig_3 | 76712 | 78394 | + | mercury(II) reductase | plus | STRESS | METAL | MERCURY | MERCURY | BLASTX | 561 | 561 | 100 | 93,23 | 561 | ACU65296.1 | mercury(II) reductase |
| 19278_plasmid_2 | *Phytobacter ursingii* | Pu-PT4a | 4 | merD | contig_3 | 78415 | 78777 | + | mercury resistance co-regulator M | plus | STRESS | METAL | MERCURY | MERCURY | BLASTX | 121 | 121 | 100 | 90,08 | 121 | AAC38221.1 | mercury resistance co-regulator MerD |
| 19278_plasmid_2 | *Phytobacter ursingii* | Pu-PT4a | 4 | merE | contig_3 | 78777 | 79010 | + | broad-spectrum mercury transpor | plus | STRESS | METAL | MERCURY | MERCURY | BLASTX | 78 | 78 | 100 | 96,15 | 78 | AAC38236.1 | broad-spectrum mercury transporter MerE |
| 19278_plasmid_2 | *Phytobacter ursingii* | Pu-PT4a | 4 | aph(3')-Ia | contig_3 | 128240 | 129052 | - | aminoglycoside O-phosphotransf | core | AMR | AMR | AMINOGLYCOSIDE | KANAMYCIN | EXACTX | 271 | 271 | 100 | 100 | 271 | WP_012695470. | aminoglycoside O-phosphotransferase APH(3')-Ia |
| 19278_plasmid_2 | *Phytobacter ursingii* | Pu-PT4a | 4 | aph(3')-Ia | contig_3 | 137001 | 137813 | - | aminoglycoside O-phosphotransf | core | AMR | AMR | AMINOGLYCOSIDE | KANAMYCIN | BLASTX | 271 | 271 | 100 | 99,63 | 271 | WP_012695470. | aminoglycoside O-phosphotransferase APH(3')-Ia |
| 19278_plasmid_2 | *Phytobacter ursingii* | Pu-PT4a | 4 | pcoS | contig_3 | 142425 | 143822 | - | copper resistance membrane spa | plus | STRESS | METAL | COPPER | COPPER | BLASTX | 466 | 466 | 100 | 98,71 | 466 | CAA58530.1 | copper resistance membrane spanning protein PcoS |
| 19278_plasmid_2 | *Phytobacter ursingii* | Pu-PT4a | 4 | pcoR | contig_3 | 143822 | 144499 | - | copper response regulator transc | plus | STRESS | METAL | COPPER | COPPER | EXACTX | 226 | 226 | 100 | 100 | 226 | CAA58529.1 | copper response regulator transcription factor PcoR |
| 19278_plasmid_2 | *Phytobacter ursingii* | Pu-PT4a | 4 | pcoD | contig_3 | 144557 | 145483 | - | copper resistance inner membran | plus | STRESS | METAL | COPPER | COPPER | EXACTX | 309 | 309 | 100 | 100 | 309 | CAA58528.1 | copper resistance inner membrane protein PcoD |
| 19278_plasmid_2 | *Phytobacter ursingii* | Pu-PT4a | 4 | pcoC | contig_3 | 145491 | 145868 | - | copper resistance system metallo | plus | STRESS | METAL | COPPER | COPPER | EXACTX | 126 | 126 | 100 | 100 | 126 | CAA58527.1 | copper resistance system metallochaperone PcoC |
| 19278_plasmid_2 | *Phytobacter ursingii* | Pu-PT4a | 4 | pcoB | contig_3 | 145911 | 146798 | - | copper-binding protein PcoB | plus | STRESS | METAL | COPPER | COPPER | BLASTX | 296 | 296 | 100 | 99,66 | 296 | CAA58526.1 | copper-binding protein PcoB |
| 19278_plasmid_2 | *Phytobacter ursingii* | Pu-PT4a | 4 | pcoA | contig_3 | 146807 | 148621 | - | multicopper oxidase PcoA | plus | STRESS | METAL | COPPER | COPPER | EXACTX | 605 | 605 | 100 | 100 | 605 | CAA58525.1 | multicopper oxidase PcoA |
| 19278_plasmid_2 | *Phytobacter ursingii* | Pu-PT4a | 4 | silP | contig_3 | 150606 | 153074 | - | Ag(+)-translocating P-type ATPas | plus | STRESS | METAL | SILVER | SILVER | BLASTX | 823 | 824 | 100 | 98,54 | 824 | AAD11750.1 | Ag(+)-translocating P-type ATPase SilP |
| 19278_plasmid_2 | *Phytobacter ursingii* | Pu-PT4a | 4 | silA | contig_3 | 153702 | 156506 | - | Cu(+)/Ag(+) efflux RND transport | plus | STRESS | METAL | COPPER/SILVER | COPPER/SILVER | PARTIALX | 935 | 1048 | 89,22 | 99,04 | 935 | AAD11749.1 | Cu(+)/Ag(+) efflux RND transporter permease subunit SilA |
| 192_chromosome | *Phytobacter diazotrophicus* | PD-PT3 | | arsR | S25873_KC:i:676423 | 1375 | 1722 | - | As(III)-sensing metalloregulatory | plus | STRESS | METAL | ARSENIC | ARSENIC | BLASTX | 116 | 116 | 100 | 90,52 | 116 | AET17094.1 | As(III)-sensing metalloregulatory transcriptional repressor ArsR |
| 192_chromosome | *Phytobacter diazotrophicus* | PD-PT3 | | oqxB | S26994_KC:i:13901583 | 16707 | 19856 | - | multidrug efflux RND transporter | core | AMR | AMR | PHENICOL/QUINOLO | PHENICOL/QUINOL | BLASTX | 1050 | 1050 | 100 | 97,05 | 1050 | WP_004174783. | multidrug efflux RND transporter permease subunit OqxB5 |
| 192_chromosome | *Phytobacter diazotrophicus* | PD-PT3 | | oqxA | S26994_KC:i:13901583 | 19883 | 21055 | - | multidrug efflux RND transporter | core | AMR | AMR | PHENICOL/QUINOLO | PHENICOL/QUINOL | BLASTX | 391 | 391 | 100 | 90,54 | 391 | WP_002914189. | multidrug efflux RND transporter periplasmic adaptor subunit Oqx |
| 192_chromosome | *Phytobacter diazotrophicus* | PD-PT3 | | fieF | S32428_KC:i:16403292 | 63619 | 64494 | - | CDF family cation-efflux transpor | plus | STRESS | METAL | NA | NA | BLASTX | 292 | 300 | 97,33 | 88,01 | 292 | BAE77395.1 | CDF family cation-efflux transporter FieF |

| | | | | | | | | | | | | | | | | | | | | | | |
|---|---|---|---|---|---|---|---|---|---|---|---|---|---|---|---|---|---|---|---|---|---|---|
| 192_chromosome | *Phytobacter diazotrophicus* | PD-PT3 | | arsC | S348045_KC:i:79926 | 52 | 474 | + | glutaredoxin-dependent arsenate | plus | STRESS | METAL | ARSENIC | ARSENATE | BLASTX | 141 | 141 | 100 | 94,33 | 141 | BAA24824.1 | glutaredoxin-dependent arsenate reductase |
| 192_plasmid_0 | *Phytobacter diazotrophicus* | PD-PT3 | 2 | merR | S24257_KC:i:1980497 | 123 | 554 | - | mercury resistance transcriptiona | plus | STRESS | METAL | MERCURY | MERCURY | BLASTX | 144 | 144 | 100 | 94,44 | 144 | AAC38229.1 | mercury resistance transcriptional regulator MerR |
| 192_plasmid_0 | *Phytobacter diazotrophicus* | PD-PT3 | 2 | merT | S24257_KC:i:1980497 | 626 | 973 | + | mercuric transport protein MerT | plus | STRESS | METAL | MERCURY | MERCURY | BLASTX | 116 | 116 | 100 | 93,97 | 116 | AAA98222.1 | mercuric transport protein MerT |
| 192_plasmid_0 | *Phytobacter diazotrophicus* | PD-PT3 | 2 | merP | S24257_KC:i:1980497 | 992 | 1261 | + | mercury resistance system peripl | plus | STRESS | METAL | MERCURY | MERCURY | BLASTX | 90 | 91 | 98,9 | 93,33 | 90 | AAA98223.1 | mercury resistance system periplasmic binding protein MerP |
| 192_plasmid_0 | *Phytobacter diazotrophicus* | PD-PT3 | 2 | merF | S24257_KC:i:1980497 | 1270 | 1512 | + | mercury resistance system transp | plus | STRESS | METAL | MERCURY | MERCURY | EXACTX | 81 | 81 | 100 | 100 | 81 | ABA25986.1 | mercury resistance system transport protein MerF |
| 192_plasmid_0 | *Phytobacter diazotrophicus* | PD-PT3 | 2 | merD | S24257_KC:i:1980497 | 3175 | 3537 | + | mercury resistance co-regulator M | plus | STRESS | METAL | MERCURY | MERCURY | BLASTX | 121 | 121 | 100 | 98,35 | 121 | AAC38221.1 | mercury resistance co-regulator MerD |
| 192_plasmid_0 | *Phytobacter diazotrophicus* | PD-PT3 | 2 | merE | S24257_KC:i:1980497 | 3537 | 3770 | + | broad-spectrum mercury transpo | plus | STRESS | METAL | MERCURY | MERCURY | EXACTX | 78 | 78 | 100 | 100 | 78 | AAC38236.1 | broad-spectrum mercury transporter MerE |
| 192_plasmid_0 | *Phytobacter diazotrophicus* | PD-PT3 | 2 | arsC | S25607_KC:i:1564212 | 52 | 474 | + | glutaredoxin-dependent arsenate | plus | STRESS | METAL | ARSENIC | ARSENATE | BLASTX | 141 | 141 | 100 | 99,29 | 141 | AAB09628.1 | glutaredoxin-dependent arsenate reductase |
| 192_plasmid_0 | *Phytobacter diazotrophicus* | PD-PT3 | 2 | arsB | S30914_KC:i:1370716 | 33 | 1319 | - | arsenite efflux transporter membr | plus | STRESS | METAL | ARSENIC | ARSENITE | BLASTX | 429 | 429 | 100 | 98,37 | 429 | BAA24823.1 | arsenite efflux transporter membrane subunit ArsB |
| 192_plasmid_0 | *Phytobacter diazotrophicus* | PD-PT3 | 2 | arsA | S30914_KC:i:1370716 | 1371 | 3119 | - | arsenite efflux transporter ATPas | plus | STRESS | METAL | ARSENIC | ARSENITE | BLASTX | 583 | 583 | 100 | 99,14 | 583 | AAB09626.1 | arsenite efflux transporter ATPase subunit ArsA |
| 192_plasmid_0 | *Phytobacter diazotrophicus* | PD-PT3 | 2 | arsD | S30914_KC:i:1370716 | 3140 | 3499 | - | arsenite efflux transporter metall | plus | STRESS | METAL | ARSENIC | ARSENITE | BLASTX | 120 | 120 | 100 | 98,33 | 120 | AAB09625.1 | arsenite efflux transporter metallochaperone ArsD |
| 192_plasmid_0 | *Phytobacter diazotrophicus* | PD-PT3 | 2 | arsR | S30914_KC:i:1370716 | 3550 | 3900 | - | As(III)-sensing metalloregulatory | plus | STRESS | METAL | ARSENIC | ARSENIC | EXACTX | 117 | 117 | 100 | 100 | 117 | AAB09624.1 | As(III)-sensing metalloregulatory transcriptional repressor ArsR |
| 192_plasmid_0 | *Phytobacter diazotrophicus* | PD-PT3 | 2 | silS | S31102_KC:i:8637907 | 24513 | 25967 | - | copper/silver sensor histidine kin | plus | STRESS | METAL | COPPER/SILVER | COPPER/SILVER | BLASTX | 485 | 491 | 98,78 | 98,14 | 485 | SPD-PT96882.1 | copper/silver sensor histidine kinase SilS |
| 192_plasmid_0 | *Phytobacter diazotrophicus* | PD-PT3 | 2 | silR | S31102_KC:i:8637907 | 25963 | 26640 | - | copper/silver response regulator | plus | STRESS | METAL | COPPER/SILVER | COPPER/SILVER | BLASTX | 226 | 226 | 100 | 97,79 | 226 | SPD-PT96883.1 | copper/silver response regulator transcription factor SilR |
| 192_plasmid_0 | *Phytobacter diazotrophicus* | PD-PT3 | 2 | silC | S31102_KC:i:8637907 | 26829 | 28211 | + | Cu(+)/Ag(+) efflux RND transport | plus | STRESS | METAL | COPPER/SILVER | COPPER/SILVER | BLASTX | 461 | 461 | 100 | 96,96 | 461 | SPD-PT96884.1 | Cu(+)/Ag(+) efflux RND transporter outer membrane channel SilC |
| 192_plasmid_0 | *Phytobacter diazotrophicus* | PD-PT3 | 2 | silF | S31102_KC:i:8637907 | 28244 | 28594 | + | Cu(+)/Ag(+) efflux RND transport | plus | STRESS | METAL | COPPER/SILVER | COPPER/SILVER | BLASTX | 117 | 117 | 100 | 96,58 | 117 | KGL71342.1 | Cu(+)/Ag(+) efflux RND transporter periplasmic metallochaperone |
| 192_plasmid_0 | *Phytobacter diazotrophicus* | PD-PT3 | 2 | silB | S31102_KC:i:8637907 | 28711 | 30000 | + | Cu(+)/Ag(+) efflux RND transport | plus | STRESS | METAL | COPPER/SILVER | COPPER/SILVER | BLASTX | 430 | 430 | 100 | 96,05 | 430 | AAD11748.1 | Cu(+)/Ag(+) efflux RND transporter periplasmic adaptor subunit Si |
| 192_plasmid_0 | *Phytobacter diazotrophicus* | PD-PT3 | 2 | silA | S31102_KC:i:8637907 | 30014 | 33157 | + | Cu(+)/Ag(+) efflux RND transport | plus | STRESS | METAL | COPPER/SILVER | COPPER/SILVER | BLASTX | 1048 | 1048 | 100 | 99,14 | 1048 | AAD11749.1 | Cu(+)/Ag(+) efflux RND transporter permease subunit SilA |
| 192_plasmid_0 | *Phytobacter diazotrophicus* | PD-PT3 | 2 | silP | S31102_KC:i:8637907 | 33785 | 36253 | + | Ag(+)-translocating P-type ATPas | plus | STRESS | METAL | SILVER | SILVER | BLASTX | 823 | 824 | 100 | 98,54 | 824 | AAD11750.1 | Ag(+)-translocating P-type ATPase SilP |
| 192_plasmid_0 | *Phytobacter diazotrophicus* | PD-PT3 | 2 | pcoA | S31102_KC:i:8637907 | 38238 | 40052 | + | multicopper oxidase PcoA | plus | STRESS | METAL | COPPER | COPPER | EXACTX | 605 | 605 | 100 | 100 | 605 | CAA58525.1 | multicopper oxidase PcoA |
| 192_plasmid_0 | *Phytobacter diazotrophicus* | PD-PT3 | 2 | pcoB | S31102_KC:i:8637907 | 40061 | 40948 | + | copper-binding protein PcoB | plus | STRESS | METAL | COPPER | COPPER | EXACTX | 296 | 296 | 100 | 100 | 296 | CAA58526.1 | copper-binding protein PcoB |
| 192_plasmid_0 | *Phytobacter diazotrophicus* | PD-PT3 | 2 | pcoC | S31102_KC:i:8637907 | 40991 | 41368 | + | copper resistance system metall | plus | STRESS | METAL | COPPER | COPPER | EXACTX | 126 | 126 | 100 | 100 | 126 | CAA58527.1 | copper resistance system metallochaperone PcoC |
| 192_plasmid_0 | *Phytobacter diazotrophicus* | PD-PT3 | 2 | pcoD | S31102_KC:i:8637907 | 41376 | 42302 | + | copper resistance inner membra | plus | STRESS | METAL | COPPER | COPPER | BLASTX | 309 | 309 | 100 | 99,68 | 309 | CAA58528.1 | copper resistance inner membrane protein PcoD |
| 192_plasmid_0 | *Phytobacter diazotrophicus* | PD-PT3 | 2 | pcoR | S31102_KC:i:8637907 | 42360 | 43037 | + | copper response regulator transc | plus | STRESS | METAL | COPPER | COPPER | BLASTX | 226 | 226 | 100 | 99,56 | 226 | CAA58529.1 | copper response regulator transcription factor PcoR |
| 192_plasmid_0 | *Phytobacter diazotrophicus* | PD-PT3 | 2 | pcoS | S31102_KC:i:8637907 | 43037 | 44434 | + | copper resistance membrane spa | plus | STRESS | METAL | COPPER | COPPER | BLASTX | 466 | 466 | 100 | 98,71 | 466 | CAA58530.1 | copper resistance membrane spanning protein PcoS |
| 19536_chromosome | *Phytobacter diazotrophicus* | PD-PT2 | | ncrA | S10139_KC:i:35636974 | 144385 | 145680 | + | Metal Resistance | plus | STRESS | METAL | NICKEL | NICKEL | EXACTX | 432 | 432 | 100 | 100 | 432 | ABF61434.1 | Metal Resistance |
| 19536_chromosome | *Phytobacter diazotrophicus* | PD-PT2 | | ncrB | S10139_KC:i:35636974 | 145789 | 146055 | + | nickel-sensing transcriptional rep | plus | STRESS | METAL | NICKEL | NICKEL | EXACTX | 89 | 89 | 100 | 100 | 89 | ABF61435.1 | nickel-sensing transcriptional repressor NcrB |
| 19536_chromosome | *Phytobacter diazotrophicus* | PD-PT2 | | ncrC | S10139_KC:i:35636974 | 146071 | 147198 | + | Ni(II)/Co(II) efflux transporter per | plus | STRESS | METAL | COPPER/NICKEL | COPPER/NICKEL | EXACTX | 376 | 376 | 100 | 100 | 376 | ADF64798.1 | Ni(II)/Co(II) efflux transporter permease subunit NcrC |
| 19536_chromosome | *Phytobacter diazotrophicus* | PD-PT2 | | ncrY | S10139_KC:i:35636974 | 147363 | 147782 | + | nickel resistance OB fold protein | plus | STRESS | METAL | NICKEL | NICKEL | EXACTX | 140 | 140 | 100 | 100 | 140 | ABF61437.1 | nickel resistance OB fold protein NcrY |
| 19536_chromosome | *Phytobacter diazotrophicus* | PD-PT2 | | oqxA | S11187_KC:i:26164386 | 195401 | 196573 | + | multidrug efflux RND transporter | core | AMR | AMR | PHENICOL/QUINOL | PHENICOL/QUINOL | BLASTX | 391 | 391 | 100 | 90,54 | 391 | WP_002914189. | multidrug efflux RND transporter periplasmic adaptor subunit Oqx |
| 19536_chromosome | *Phytobacter diazotrophicus* | PD-PT2 | | oqxB | S11187_KC:i:26164386 | 196600 | 199749 | + | multidrug efflux RND transporter | core | AMR | AMR | PHENICOL/QUINOL | PHENICOL/QUINOL | BLASTX | 1050 | 1050 | 100 | 97,05 | 1050 | WP_004174783. | multidrug efflux RND transporter permease subunit OqxB5 |
| 19536_chromosome | *Phytobacter diazotrophicus* | PD-PT2 | | fieF | S11528_KC:i:13738598 | 66655 | 67530 | - | CDF family cation-efflux transpor | plus | STRESS | METAL | NA | NA | BLASTX | 292 | 300 | 97,33 | 88,36 | 292 | BAE77395.1 | CDF family cation-efflux transporter FieF |
| 19536_chromosome | *Phytobacter diazotrophicus* | PD-PT2 | | pcoS | S6681_KC:i:2670487 | 1180 | 2577 | - | copper resistance membrane spa | plus | STRESS | METAL | COPPER | COPPER | BLASTX | 466 | 466 | 100 | 98,71 | 466 | CAA58530.1 | copper resistance membrane spanning protein PcoS |
| 19536_chromosome | *Phytobacter diazotrophicus* | PD-PT2 | | pcoR | S6681_KC:i:2670487 | 2577 | 3254 | - | copper response regulator transc | plus | STRESS | METAL | COPPER | COPPER | EXACTX | 226 | 226 | 100 | 100 | 226 | CAA58529.1 | copper response regulator transcription factor PcoR |
| 19536_chromosome | *Phytobacter diazotrophicus* | PD-PT2 | | pcoD | S6681_KC:i:2670487 | 3312 | 4238 | - | copper resistance inner membra | plus | STRESS | METAL | COPPER | COPPER | EXACTX | 309 | 309 | 100 | 100 | 309 | CAA58528.1 | copper resistance inner membrane protein PcoD |
| 19536_chromosome | *Phytobacter diazotrophicus* | PD-PT2 | | pcoC | S6681_KC:i:2670487 | 4246 | 4623 | - | copper resistance system metall | plus | STRESS | METAL | COPPER | COPPER | EXACTX | 126 | 126 | 100 | 100 | 126 | CAA58527.1 | copper resistance system metallochaperone PcoC |
| 19536_chromosome | *Phytobacter diazotrophicus* | PD-PT2 | | pcoB | S6681_KC:i:2670487 | 4666 | 5553 | - | copper-binding protein PcoB | plus | STRESS | METAL | COPPER | COPPER | BLASTX | 296 | 296 | 100 | 99,66 | 296 | CAA58526.1 | copper-binding protein PcoB |
| 19536_chromosome | *Phytobacter diazotrophicus* | PD-PT2 | | pcoA | S6681_KC:i:2670487 | 5562 | 7376 | - | multicopper oxidase PcoA | plus | STRESS | METAL | COPPER | COPPER | EXACTX | 605 | 605 | 100 | 100 | 605 | CAA58525.1 | multicopper oxidase PcoA |
| 19536_chromosome | *Phytobacter diazotrophicus* | PD-PT2 | | silP | S6681_KC:i:2670487 | 9361 | 11835 | - | Ag(+)-translocating P-type ATPas | plus | STRESS | METAL | SILVER | SILVER | BLASTX | 825 | 824 | 100 | 96,37 | 826 | AAD11750.1 | Ag(+)-translocating P-type ATPase SilP |
| 19536_chromosome | *Phytobacter diazotrophicus* | PD-PT2 | | silA | S6681_KC:i:2670487 | 12463 | 15606 | - | Cu(+)/Ag(+) efflux RND transport | plus | STRESS | METAL | COPPER/SILVER | COPPER/SILVER | BLASTX | 1048 | 1048 | 100 | 99,24 | 1048 | AAD11749.1 | Cu(+)/Ag(+) efflux RND transporter permease subunit SilA |
| 19536_chromosome | *Phytobacter diazotrophicus* | PD-PT2 | | silB | S6681_KC:i:2670487 | 15620 | 16909 | - | Cu(+)/Ag(+) efflux RND transport | plus | STRESS | METAL | COPPER/SILVER | COPPER/SILVER | BLASTX | 430 | 430 | 100 | 96,98 | 430 | AAD11748.1 | Cu(+)/Ag(+) efflux RND transporter periplasmic adaptor subunit Si |
| 19536_chromosome | *Phytobacter diazotrophicus* | PD-PT2 | | silF | S6681_KC:i:2670487 | 17026 | 17376 | - | Cu(+)/Ag(+) efflux RND transport | plus | STRESS | METAL | COPPER/SILVER | COPPER/SILVER | BLASTX | 117 | 117 | 100 | 98,29 | 117 | KGL71342.1 | Cu(+)/Ag(+) efflux RND transporter periplasmic metallochaperone |
| 19536_chromosome | *Phytobacter diazotrophicus* | PD-PT2 | | silC | S6681_KC:i:2670487 | 17408 | 18790 | - | Cu(+)/Ag(+) efflux RND transport | plus | STRESS | METAL | COPPER/SILVER | COPPER/SILVER | EXACTX | 461 | 461 | 100 | 100 | 461 | SPD-PT96884.1 | Cu(+)/Ag(+) efflux RND transporter outer membrane channel SilC |
| 19536_chromosome | *Phytobacter diazotrophicus* | PD-PT2 | | silR | S6681_KC:i:2670487 | 18980 | 19657 | + | copper/silver response regulator | plus | STRESS | METAL | COPPER/SILVER | COPPER/SILVER | EXACTX | 226 | 226 | 100 | 100 | 226 | SPD-PT96883.1 | copper/silver response regulator transcription factor SilR |
| 19536_chromosome | *Phytobacter diazotrophicus* | PD-PT2 | | silS | S6681_KC:i:2670487 | 19653 | 21125 | + | copper/silver sensor histidine kin | plus | STRESS | METAL | COPPER/SILVER | COPPER/SILVER | BLASTX | 491 | 491 | 100 | 99,19 | 491 | SPD-PT96882.1 | copper/silver sensor histidine kinase SilS |
| 19536_chromosome | *Phytobacter diazotrophicus* | PD-PT2 | | silE | S6681_KC:i:2670487 | 21379 | 21807 | + | silver-binding protein SilE | plus | STRESS | METAL | SILVER | SILVER | BLASTX | 143 | 143 | 100 | 92,31 | 143 | AAD11743.1 | silver-binding protein SilE |
| 19536_chromosome | *Phytobacter diazotrophicus* | PD-PT2 | | arsC | S9699_KC:i:9073083 | 36874 | 37296 | - | glutaredoxin-dependent arsenate | plus | STRESS | METAL | ARSENIC | ARSENATE | BLASTX | 141 | 141 | 100 | 92,2 | 141 | BAA24824.1 | glutaredoxin-dependent arsenate reductase |
| 20006_chromosome | *Phytobacter diazotrophicus* | PD-PT1 | | pcoS | S179117_KC:i:5789786 | 993 | 2390 | - | copper resistance membrane spa | plus | STRESS | METAL | COPPER | COPPER | BLASTX | 466 | 466 | 100 | 98,71 | 466 | CAA58530.1 | copper resistance membrane spanning protein PcoS |
| 20006_chromosome | *Phytobacter diazotrophicus* | PD-PT1 | | pcoR | S179117_KC:i:5789786 | 2390 | 3067 | - | copper response regulator transc | plus | STRESS | METAL | COPPER | COPPER | BLASTX | 226 | 226 | 100 | 99,56 | 226 | CAA58529.1 | copper response regulator transcription factor PcoR |
| 20006_chromosome | *Phytobacter diazotrophicus* | PD-PT1 | | pcoD | S179117_KC:i:5789786 | 3125 | 4051 | - | copper resistance inner membra | plus | STRESS | METAL | COPPER | COPPER | BLASTX | 309 | 309 | 100 | 99,68 | 309 | CAA58528.1 | copper resistance inner membrane protein PcoD |
| 20006_chromosome | *Phytobacter diazotrophicus* | PD-PT1 | | pcoC | S179117_KC:i:5789786 | 4059 | 4436 | - | copper resistance system metall | plus | STRESS | METAL | COPPER | COPPER | EXACTX | 126 | 126 | 100 | 100 | 126 | CAA58527.1 | copper resistance system metallochaperone PcoC |
| 20006_chromosome | *Phytobacter diazotrophicus* | PD-PT1 | | pcoB | S179117_KC:i:5789786 | 4479 | 5366 | - | copper-binding protein PcoB | plus | STRESS | METAL | COPPER | COPPER | EXACTX | 296 | 296 | 100 | 100 | 296 | CAA58526.1 | copper-binding protein PcoB |
| 20006_chromosome | *Phytobacter diazotrophicus* | PD-PT1 | | pcoA | S179117_KC:i:5789786 | 5375 | 7189 | - | multicopper oxidase PcoA | plus | STRESS | METAL | COPPER | COPPER | EXACTX | 605 | 605 | 100 | 100 | 605 | CAA58525.1 | multicopper oxidase PcoA |
| 20006_chromosome | *Phytobacter diazotrophicus* | PD-PT1 | | silP | S179117_KC:i:5789786 | 9174 | 11642 | - | Ag(+)-translocating P-type ATPas | plus | STRESS | METAL | SILVER | SILVER | BLASTX | 823 | 824 | 100 | 98,3 | 824 | AAD11750.1 | Ag(+)-translocating P-type ATPase SilP |
| 20006_chromosome | *Phytobacter diazotrophicus* | PD-PT1 | | silA | S179117_KC:i:5789786 | 12270 | 15413 | - | Cu(+)/Ag(+) efflux RND transport | plus | STRESS | METAL | COPPER/SILVER | COPPER/SILVER | BLASTX | 1048 | 1048 | 100 | 99,33 | 1048 | AAD11749.1 | Cu(+)/Ag(+) efflux RND transporter permease subunit SilA |
| 20006_chromosome | *Phytobacter diazotrophicus* | PD-PT1 | | silB | S179117_KC:i:5789786 | 15427 | 16716 | - | Cu(+)/Ag(+) efflux RND transport | plus | STRESS | METAL | COPPER/SILVER | COPPER/SILVER | BLASTX | 430 | 430 | 100 | 96,28 | 430 | AAD11748.1 | Cu(+)/Ag(+) efflux RND transporter periplasmic adaptor subunit Si |
| 20006_chromosome | *Phytobacter diazotrophicus* | PD-PT1 | | silF | S179117_KC:i:5789786 | 16833 | 17183 | - | Cu(+)/Ag(+) efflux RND transport | plus | STRESS | METAL | COPPER/SILVER | COPPER/SILVER | BLASTX | 117 | 117 | 100 | 96,58 | 117 | KGL71342.1 | Cu(+)/Ag(+) efflux RND transporter periplasmic metallochaperone |
| 20006_chromosome | *Phytobacter diazotrophicus* | PD-PT1 | | silC | S179117_KC:i:5789786 | 17216 | 18598 | - | Cu(+)/Ag(+) efflux RND transport | plus | STRESS | METAL | COPPER/SILVER | COPPER/SILVER | BLASTX | 461 | 461 | 100 | 96,96 | 461 | SPD-PT96884.1 | Cu(+)/Ag(+) efflux RND transporter outer membrane channel SilC |
| 20006_chromosome | *Phytobacter diazotrophicus* | PD-PT1 | | silR | S179117_KC:i:5789786 | 18788 | 19465 | + | copper/silver response regulator | plus | STRESS | METAL | COPPER/SILVER | COPPER/SILVER | BLASTX | 226 | 226 | 100 | 97,79 | 226 | SPD-PT96883.1 | copper/silver response regulator transcription factor SilR |
| 20006_chromosome | *Phytobacter diazotrophicus* | PD-PT1 | | silS | S179117_KC:i:5789786 | 19461 | 20930 | + | copper/silver sensor histidine kin | plus | STRESS | METAL | COPPER/SILVER | COPPER/SILVER | BLASTX | 490 | 491 | 99,8 | 98,78 | 490 | SPD-PT96882.1 | copper/silver sensor histidine kinase SilS |
| 20006_chromosome | *Phytobacter diazotrophicus* | PD-PT1 | | arsC | S179939_KC:i:17961009 | 36873 | 37295 | - | glutaredoxin-dependent arsenate | plus | STRESS | METAL | ARSENIC | ARSENATE | BLASTX | 141 | 141 | 100 | 92,2 | 141 | BAA24824.1 | glutaredoxin-dependent arsenate reductase |
| 20006_chromosome | *Phytobacter diazotrophicus* | PD-PT1 | | oqxB | S184225_KC:i:3336263 | 3691 | 6840 | - | multidrug efflux RND transporter | core | AMR | AMR | PHENICOL/QUINOL | PHENICOL/QUINOL | BLASTX | 1050 | 1050 | 100 | 97,05 | 1050 | WP_004174783. | multidrug efflux RND transporter permease subunit OqxB5 |
| 20006_chromosome | *Phytobacter diazotrophicus* | PD-PT1 | | oqxA | S184225_KC:i:3336263 | 6867 | 8039 | - | multidrug efflux RND transporter | core | AMR | AMR | PHENICOL/QUINOL | PHENICOL/QUINOL | BLASTX | 391 | 391 | 100 | 90,54 | 391 | WP_002914189. | multidrug efflux RND transporter periplasmic adaptor subunit Oqx |
| 20006_chromosome | *Phytobacter diazotrophicus* | PD-PT1 | | fieF | S184267_KC:i:41453846 | 61242 | 62117 | + | CDF family cation-efflux transpor | plus | STRESS | METAL | NA | NA | BLASTX | 292 | 300 | 97,33 | 88,36 | 292 | BAE77395.1 | CDF family cation-efflux transporter FieF |
| 20006_plasmid_0 | *Phytobacter diazotrophicus* | PD-PT1 | 1 | qnrB4 | S124011_KC:i:4041641 | 8774 | 9415 | - | quinolone resistance pentapeptid | core | AMR | AMR | QUINOLONE | QUINOLONE | ALLELEX | 214 | 214 | 100 | 100 | 214 | WP_017900990. | quinolone resistance pentapeptide repeat protein QnrB4 |
| 20006_plasmid_0 | *Phytobacter diazotrophicus* | PD-PT1 | 1 | blaDHA-7 | S124011_KC:i:4041641 | 13542 | 14678 | - | extended-spectrum class C beta- | core | AMR | AMR | BETA-LACTAM | CEPHALOSPORIN | ALLELEX | 379 | 379 | 100 | 100 | 379 | WP_058648119. | extended-spectrum class C beta-lactamase DHA-7 |
| 20006_plasmid_0 | *Phytobacter diazotrophicus* | PD-PT1 | 1 | qacE | S160513_KC:i:554170 | 2 | 274 | + | quaternary ammonium compoun | core | STRESS | BIOCIDE | QUATERNARY AMM | QUATERNARY AMM | PARTIAL_CO | 91 | 115 | 79,13 | 100 | 91 | WP_000679427. | quaternary ammonium compound efflux SMR transporter QacE de |
| 20006_plasmid_0 | *Phytobacter diazotrophicus* | PD-PT1 | 1 | sul1 | S160513_KC:i:554170 | 271 | 1107 | + | sulfonamide-resistant dihydropte | core | AMR | AMR | SULFONAMIDE | SULFONAMIDE | EXACTX | 279 | 279 | 100 | 100 | 279 | WP_000259031. | sulfonamide-resistant dihydropteroate synthase Sul1 |
| 20006_plasmid_0 | *Phytobacter diazotrophicus* | PD-PT1 | 1 | merE | S178015_KC:i:5694752 | 4388 | 4621 | - | broad-spectrum mercury transpo | plus | STRESS | METAL | MERCURY | MERCURY | BLASTX | 78 | 78 | 100 | 96,15 | 78 | AAC38236.1 | broad-spectrum mercury transporter MerE |
| 20006_plasmid_0 | *Phytobacter diazotrophicus* | PD-PT1 | 1 | merD | S178015_KC:i:5694752 | 4621 | 4983 | - | mercury resistance co-regulator M | plus | STRESS | METAL | MERCURY | MERCURY | BLASTX | 121 | 121 | 100 | 90,08 | 121 | AAC38221.1 | mercury resistance co-regulator MerD |
| 20006_plasmid_0 | *Phytobacter diazotrophicus* | PD-PT1 | 1 | merA | S178015_KC:i:5694752 | 5004 | 6686 | - | mercury(II) reductase | plus | STRESS | METAL | MERCURY | MERCURY | BLASTX | 561 | 561 | 100 | 93,05 | 561 | ACU65296.1 | mercury(II) reductase |
| 20006_plasmid_0 | *Phytobacter diazotrophicus* | PD-PT1 | 1 | merT | S178015_KC:i:5694752 | 7472 | 7816 | - | mercuric transport protein MerT | plus | STRESS | METAL | MERCURY | MERCURY | BLASTX | 115 | 116 | 99,14 | 99,13 | 115 | CAA70196.1 | mercuric transport protein MerT |
| 20006_plasmid_0 | *Phytobacter diazotrophicus* | PD-PT1 | 1 | merR | S178015_KC:i:5694752 | 7906 | 8331 | + | mercury resistance transcriptiona | plus | STRESS | METAL | MERCURY | MERCURY | BLASTX | 142 | 144 | 98,61 | 92,96 | 142 | CAA77320.1 | mercury resistance transcriptional regulator MerR |
| 20006_plasmid_0 | *Phytobacter diazotrophicus* | PD-PT1 | 1 | blaTEM-1 | S178015_KC:i:5694752 | 14930 | 15787 | - | broad-spectrum class A beta-lact | core | AMR | AMR | BETA-LACTAM | BETA-LACTAM | ALLELEX | 286 | 286 | 100 | 100 | 286 | WP_000027057. | broad-spectrum class A beta-lactamase TEM-1 |
| 20006_plasmid_0 | *Phytobacter diazotrophicus* | PD-PT1 | 1 | ere(A) | S179121_KC:i:2137909 | 334 | 1371 | - | EreA family erythromycin esteras | core | AMR | AMR | MACROLIDE | ERYTHROMYCIN | PARTIALX | 346 | 408 | 84,8 | 100 | 346 | WP_021566672. | EreA family erythromycin esterase |
| 20006_plasmid_0 | *Phytobacter diazotrophicus* | PD-PT1 | 1 | arr | S179121_KC:i:2137909 | 2255 | 2665 | - | NAD(+)--rifampin ADP-ribosyltra | core | AMR | AMR | RIFAMYCIN | RIFAMYCIN | EXACTX | 137 | 137 | 100 | 100 | 137 | WP_012695486. | NAD(+)--rifampin ADP-ribosyltransferase |
| 20006_plasmid_0 | *Phytobacter diazotrophicus* | PD-PT1 | 1 | aac(3)-IIg | S179121_KC:i:2137909 | 2796 | 3602 | - | aminoglycoside N-acetyltransfera | core | AMR | AMR | AMINOGLYCOSIDE | GENTAMICIN | EXACTX | 269 | 269 | 100 | 100 | 269 | WP_012695485. | aminoglycoside N-acetyltransferase AAC(3)-IIg |
| 20006_plasmid_0 | *Phytobacter diazotrophicus* | PD-PT1 | 1 | aac(6')-IIc | S179121_KC:i:2137909 | 5690 | 6268 | - | aminoglycoside N-acetyltransfera | core | AMR | AMR | AMINOGLYCOSIDE | GENTAMICIN/KANA | EXACTX | 193 | 193 | 100 | 100 | 193 | WP_012695484. | aminoglycoside N-acetyltransferase AAC(6')-IIc |
| 20006_plasmid_0 | *Phytobacter diazotrophicus* | PD-PT1 | 1 | blaSHV-12 | S629712_KC:i:1216533 | 3606 | 4463 | - | extended-spectrum class A beta-l | core | AMR | AMR | BETA-LACTAM | CEFIDEROCOL/CEF | ALLELEX | 286 | 286 | 100 | 100 | 286 | WP_002904004. | extended-spectrum class A beta-lactamase SHV-12 |
| 20165_chromosome | *Phytobacter diazotrophicus* | | | oqxA | S187152_KC:i:972832 | 6118 | 7290 | + | multidrug efflux RND transporter | core | AMR | AMR | PHENICOL/QUINOL | PHENICOL/QUINOL | BLASTX | 391 | 391 | 100 | 90,54 | 391 | WP_002914189. | multidrug efflux RND transporter periplasmic adaptor subunit Oqx |
| 20165_chromosome | *Phytobacter diazotrophicus* | | | oqxB | S187152_KC:i:972832 | 7317 | 10466 | + | multidrug efflux RND transporter | core | AMR | AMR | PHENICOL/QUINOL | PHENICOL/QUINOL | BLASTX | 1050 | 1050 | 100 | 97,05 | 1050 | WP_004174783. | multidrug efflux RND transporter permease subunit OqxB5 |
| 20165_chromosome | *Phytobacter diazotrophicus* | | | silS | S187920_KC:i:1837761 | 6820 | 8289 | - | copper/silver sensor histidine kin | plus | STRESS | METAL | COPPER/SILVER | COPPER/SILVER | BLASTX | 490 | 491 | 99,8 | 98,98 | 490 | SPD-PT96882.1 | copper/silver sensor histidine kinase SilS |
| 20165_chromosome | *Phytobacter diazotrophicus* | | | silR | S187920_KC:i:1837761 | 8285 | 8962 | - | copper/silver response regulator | plus | STRESS | METAL | COPPER/SILVER | COPPER/SILVER | BLASTX | 226 | 226 | 100 | 97,79 | 226 | SPD-PT96883.1 | copper/silver response regulator transcription factor SilR |
| 20165_chromosome | *Phytobacter diazotrophicus* | | | silC | S187920_KC:i:1837761 | 9152 | 10534 | + | Cu(+)/Ag(+) efflux RND transport | plus | STRESS | METAL | COPPER/SILVER | COPPER/SILVER | BLASTX | 461 | 461 | 100 | 96,96 | 461 | SPD-PT96884.1 | Cu(+)/Ag(+) efflux RND transporter outer membrane channel SilC |
| 20165_chromosome | *Phytobacter diazotrophicus* | | | silF | S187920_KC:i:1837761 | 10567 | 10917 | + | Cu(+)/Ag(+) efflux RND transport | plus | STRESS | METAL | COPPER/SILVER | COPPER/SILVER | BLASTX | 117 | 117 | 100 | 96,58 | 117 | KGL71342.1 | Cu(+)/Ag(+) efflux RND transporter periplasmic metallochaperone |
| 20165_chromosome | *Phytobacter diazotrophicus* | | | silB | S187920_KC:i:1837761 | 11034 | 12323 | + | Cu(+)/Ag(+) efflux RND transport | plus | STRESS | METAL | COPPER/SILVER | COPPER/SILVER | BLASTX | 430 | 430 | 100 | 96,28 | 430 | AAD11748.1 | Cu(+)/Ag(+) efflux RND transporter periplasmic adaptor subunit Si |
| 20165_chromosome | *Phytobacter diazotrophicus* | | | silA | S187920_KC:i:1837761 | 12337 | 15480 | + | Cu(+)/Ag(+) efflux RND transport | plus | STRESS | METAL | COPPER/SILVER | COPPER/SILVER | BLASTX | 1048 | 1048 | 100 | 99,33 | 1048 | AAD11749.1 | Cu(+)/Ag(+) efflux RND transporter permease subunit SilA |
| 20165_chromosome | *Phytobacter diazotrophicus* | | | silP | S187920_KC:i:1837761 | 16108 | 18576 | + | Ag(+)-translocating P-type ATPas | plus | STRESS | METAL | SILVER | SILVER | BLASTX | 823 | 824 | 100 | 98,54 | 824 | AAD11750.1 | Ag(+)-translocating P-type ATPase SilP |
| 20165_chromosome | *Phytobacter diazotrophicus* | | | pcoA | S187920_KC:i:1837761 | 20561 | 22375 | + | multicopper oxidase PcoA | plus | STRESS | METAL | COPPER | COPPER | EXACTX | 605 | 605 | 100 | 100 | 605 | CAA58525.1 | multicopper oxidase PcoA |
| 20165_chromosome | *Phytobacter diazotrophicus* | | | pcoB | S187920_KC:i:1837761 | 22384 | 23271 | + | copper-binding protein PcoB | plus | STRESS | METAL | COPPER | COPPER | EXACTX | 296 | 296 | 100 | 100 | 296 | CAA58526.1 | copper-binding protein PcoB |
| 20165_chromosome | *Phytobacter diazotrophicus* | | | pcoC | S187920_KC:i:1837761 | 23314 | 23691 | + | copper resistance system metall | plus | STRESS | METAL | COPPER | COPPER | EXACTX | 126 | 126 | 100 | 100 | 126 | CAA58527.1 | copper resistance system metallochaperone PcoC |

| | | | | | | | | | | | | | | | | | | | | | | |
|---|---|---|---|---|---|---|---|---|---|---|---|---|---|---|---|---|---|---|---|---|---|---|
| 20165_chromosome | *Phytobacter diazotrophicus* | | | pcoD | S187920_KC:i:1837761 | 23699 | 24625 | + | copper resistance inner membra | plus | STRESS | METAL | COPPER | COPPER | BLASTX | 309 | 309 | 100 | 99,68 | 309 | CAA58528.1 | copper resistance inner membrane protein PcoD |
| 20165_chromosome | *Phytobacter diazotrophicus* | | | pcoR | S187920_KC:i:1837761 | 24683 | 25360 | + | copper response regulator trans | plus | STRESS | METAL | COPPER | COPPER | BLASTX | 226 | 226 | 100 | 99,56 | 226 | CAA58529.1 | copper response regulator transcription factor PcoR |
| 20165_chromosome | *Phytobacter diazotrophicus* | | | pcoS | S187920_KC:i:1837761 | 25360 | 26757 | + | copper resistance membrane spa | plus | STRESS | METAL | COPPER | COPPER | BLASTX | 466 | 466 | 100 | 98,71 | 466 | CAA58530.1 | copper resistance membrane spanning protein PcoS |
| 20165_chromosome | *Phytobacter diazotrophicus* | | | arsC | S4815_KC:i:4307812 | 29477 | 29899 | + | glutaredoxin-dependent arsenate | plus | STRESS | METAL | ARSENIC | ARSENATE | BLASTX | 141 | 141 | 100 | 92,2 | 141 | BAA24824.1 | glutaredoxin-dependent arsenate reductase |
| 20165_chromosome | *Phytobacter diazotrophicus* | | | fieF | S8084_KC:i:8618399 | 65078 | 65953 | - | CDF family cation-efflux transpor | plus | STRESS | METAL | NA | NA | BLASTX | 292 | 300 | 97,33 | 88,36 | 292 | BAE77395.1 | CDF family cation-efflux transporter FieF |
| 228_chromosome | *Phytobacter diazotrophicus* | PD-PT4 | | arsC | contig_1 | 2496891 | 2497313 | + | glutaredoxin-dependent arsenate | plus | STRESS | METAL | ARSENIC | ARSENATE | BLASTX | 141 | 141 | 100 | 92,2 | 141 | AAA21096.1 | glutaredoxin-dependent arsenate reductase |
| 228_chromosome | *Phytobacter diazotrophicus* | PD-PT4 | | oqxA | contig_1 | 3201941 | 3203113 | + | multidrug efflux RND transporter | core | AMR | AMR | PHENICOL/QUINOL | PHENICOL/QUINOL | BLASTX | 391 | 391 | 100 | 90,79 | 391 | WP_002914189. | multidrug efflux RND transporter periplasmic adaptor subunit Oqx |
| 228_chromosome | *Phytobacter diazotrophicus* | PD-PT4 | | oqxB | contig_1 | 3203138 | 3206287 | + | multidrug efflux RND transporter | core | AMR | AMR | PHENICOL/QUINOL | PHENICOL/QUINOL | BLASTX | 1050 | 1050 | 100 | 97,05 | 1050 | WP_004174783. | multidrug efflux RND transporter permease subunit OqxB5 |
| 228_chromosome | *Phytobacter diazotrophicus* | PD-PT4 | | fieF | contig_1 | 5372601 | 5373476 | - | CDF family cation-efflux transpor | plus | STRESS | METAL | NA | NA | BLASTX | 292 | 300 | 97,33 | 92,12 | 292 | BAE77395.1 | CDF family cation-efflux transporter FieF |
| 228_plasmid_AA831 | *Phytobacter diazotrophicus* | PD-PT4 | 2 | terD | contig_2 | 9934 | 10509 | - | tellurium resistance membrane p | plus | STRESS | METAL | TELLURIUM | TELLURIUM | BLASTX | 192 | 192 | 100 | 95,83 | 192 | AAA98292.1 | tellurium resistance membrane protein TerD |
| 228_plasmid_AA831 | *Phytobacter diazotrophicus* | PD-PT4 | 2 | terC | contig_2 | 10551 | 11588 | - | tellurium resistance membrane p | plus | STRESS | METAL | TELLURIUM | TELLURIUM | BLASTX | 346 | 346 | 100 | 95,38 | 346 | AAA98291.1 | tellurium resistance membrane protein TerC |
| 228_plasmid_AA831 | *Phytobacter diazotrophicus* | PD-PT4 | 2 | terB | contig_2 | 11615 | 12067 | - | tellurium resistance membrane p | plus | STRESS | METAL | TELLURIUM | TELLURIUM | BLASTX | 151 | 151 | 100 | 94,7 | 151 | ACI12150.1 | tellurium resistance membrane protein TerB |
| 228_plasmid_AA831 | *Phytobacter diazotrophicus* | PD-PT4 | 2 | arsC | contig_2 | 34845 | 35267 | - | glutaredoxin-dependent arsenate | plus | STRESS | METAL | ARSENIC | ARSENATE | BLASTX | 141 | 141 | 100 | 97,16 | 141 | AAB09628.1 | glutaredoxin-dependent arsenate reductase |
| 228_plasmid_AA831 | *Phytobacter diazotrophicus* | PD-PT4 | 2 | arsB | contig_2 | 35283 | 36569 | - | arsenite efflux transporter memb | plus | STRESS | METAL | ARSENIC | ARSENITE | BLASTX | 429 | 429 | 100 | 97,9 | 429 | BAA24823.1 | arsenite efflux transporter membrane subunit ArsB |
| 228_plasmid_AA831 | *Phytobacter diazotrophicus* | PD-PT4 | 2 | arsA | contig_2 | 36621 | 38369 | - | arsenite efflux transporter ATPas | plus | STRESS | METAL | ARSENIC | ARSENITE | BLASTX | 583 | 583 | 100 | 95,88 | 583 | AAB09626.1 | arsenite efflux transporter ATPase subunit ArsA |
| 228_plasmid_AA831 | *Phytobacter diazotrophicus* | PD-PT4 | 2 | arsD | contig_2 | 38390 | 38749 | - | arsenite efflux transporter metall | plus | STRESS | METAL | ARSENIC | ARSENITE | BLASTX | 120 | 120 | 100 | 94,17 | 120 | AAB09625.1 | arsenite efflux transporter metallochaperone ArsD |
| 228_plasmid_AA831 | *Phytobacter diazotrophicus* | PD-PT4 | 2 | arsR | contig_2 | 38800 | 39150 | - | As(III)-sensing metalloregulatory | plus | STRESS | METAL | ARSENIC | ARSENIC | BLASTX | 117 | 117 | 100 | 98,29 | 117 | AAB09624.1 | As(III)-sensing metalloregulatory transcriptional repressor ArsR |
| 228_plasmid_AA831 | *Phytobacter diazotrophicus* | PD-PT4 | 2 | pcoS | contig_2 | 53293 | 54690 | - | copper resistance membrane spa | plus | STRESS | METAL | COPPER | COPPER | BLASTX | 466 | 466 | 100 | 98,71 | 466 | CAA58530.1 | copper resistance membrane spanning protein PcoS |
| 228_plasmid_AA831 | *Phytobacter diazotrophicus* | PD-PT4 | 2 | pcoR | contig_2 | 54690 | 55367 | - | copper response regulator trans | plus | STRESS | METAL | COPPER | COPPER | EXACTX | 226 | 226 | 100 | 100 | 226 | CAA58529.1 | copper response regulator transcription factor PcoR |
| 228_plasmid_AA831 | *Phytobacter diazotrophicus* | PD-PT4 | 2 | pcoD | contig_2 | 55425 | 56351 | - | copper resistance inner membra | plus | STRESS | METAL | COPPER | COPPER | EXACTX | 309 | 309 | 100 | 100 | 309 | CAA58528.1 | copper resistance inner membrane protein PcoD |
| 228_plasmid_AA831 | *Phytobacter diazotrophicus* | PD-PT4 | 2 | pcoC | contig_2 | 56359 | 56736 | - | copper resistance system metall | plus | STRESS | METAL | COPPER | COPPER | EXACTX | 126 | 126 | 100 | 100 | 126 | CAA58527.1 | copper resistance system metallochaperone PcoC |
| 228_plasmid_AA831 | *Phytobacter diazotrophicus* | PD-PT4 | 2 | pcoB | contig_2 | 56779 | 57666 | - | copper-binding protein PcoB | plus | STRESS | METAL | COPPER | COPPER | BLASTX | 296 | 296 | 100 | 99,66 | 296 | CAA58526.1 | copper-binding protein PcoB |
| 228_plasmid_AA831 | *Phytobacter diazotrophicus* | PD-PT4 | 2 | pcoA | contig_2 | 57675 | 59489 | - | multicopper oxidase PcoA | plus | STRESS | METAL | COPPER | COPPER | BLASTX | 605 | 605 | 100 | 99,83 | 605 | CAA58525.1 | multicopper oxidase PcoA |
| 228_plasmid_AA831 | *Phytobacter diazotrophicus* | PD-PT4 | 2 | silP | contig_2 | 61474 | 63942 | - | Ag(+)-translocating P-type ATPas | plus | STRESS | METAL | SILVER | SILVER | BLASTX | 823 | 824 | 100 | 97,21 | 824 | AAD11750.1 | Ag(+)-translocating P-type ATPase SilP |
| 228_plasmid_AA831 | *Phytobacter diazotrophicus* | PD-PT4 | 2 | silA | contig_2 | 64570 | 67713 | - | Cu(+)/Ag(+) efflux RND transport | plus | STRESS | METAL | COPPER/SILVER | COPPER/SILVER | BLASTX | 1048 | 1048 | 100 | 99,05 | 1048 | AAD11749.1 | Cu(+)/Ag(+) efflux RND transporter permease subunit SilA |
| 228_plasmid_AA831 | *Phytobacter diazotrophicus* | PD-PT4 | 2 | silB | contig_2 | 67727 | 69016 | - | Cu(+)/Ag(+) efflux RND transport | plus | STRESS | METAL | COPPER/SILVER | COPPER/SILVER | BLASTX | 430 | 430 | 100 | 95,81 | 430 | AAD11748.1 | Cu(+)/Ag(+) efflux RND transporter periplasmic adaptor subunit Si |
| 228_plasmid_AA831 | *Phytobacter diazotrophicus* | PD-PT4 | 2 | silF | contig_2 | 69133 | 69483 | - | Cu(+)/Ag(+) efflux RND transport | plus | STRESS | METAL | COPPER/SILVER | COPPER/SILVER | BLASTX | 117 | 117 | 100 | 96,58 | 117 | KGL71342.1 | Cu(+)/Ag(+) efflux RND transporter periplasmic metallochaperone |
| 228_plasmid_AA831 | *Phytobacter diazotrophicus* | PD-PT4 | 2 | silC | contig_2 | 69516 | 70898 | - | Cu(+)/Ag(+) efflux RND transport | plus | STRESS | METAL | COPPER/SILVER | COPPER/SILVER | BLASTX | 461 | 461 | 100 | 96,96 | 461 | SPD-PT96884.1 | Cu(+)/Ag(+) efflux RND transporter outer membrane channel SilC |
| 228_plasmid_AA831 | *Phytobacter diazotrophicus* | PD-PT4 | 2 | silR | contig_2 | 71088 | 71765 | + | copper/silver response regulator | plus | STRESS | METAL | COPPER/SILVER | COPPER/SILVER | BLASTX | 226 | 226 | 100 | 96,9 | 226 | SPD-PT96883.1 | copper/silver response regulator transcription factor SilR |
| 228_plasmid_AA831 | *Phytobacter diazotrophicus* | PD-PT4 | 2 | silS | contig_2 | 71761 | 73230 | + | copper/silver sensor histidine kin | plus | STRESS | METAL | COPPER/SILVER | COPPER/SILVER | BLASTX | 490 | 491 | 99,8 | 98,98 | 490 | SPD-PT96882.1 | copper/silver sensor histidine kinase SilS |
| 228_plasmid_AA831 | *Phytobacter diazotrophicus* | PD-PT4 | 2 | ncrY | contig_2 | 102736 | 103155 | - | nickel resistance OB fold protein | plus | STRESS | METAL | NICKEL | NICKEL | EXACTX | 140 | 140 | 100 | 100 | 140 | ABF61437.1 | nickel resistance OB fold protein NcrY |
| 228_plasmid_AA831 | *Phytobacter diazotrophicus* | PD-PT4 | 2 | ncrC | contig_2 | 103320 | 104447 | - | Ni(II)/Co(II) efflux transporter per | plus | STRESS | METAL | COPPER/NICKEL | COPPER/NICKEL | EXACTX | 376 | 376 | 100 | 100 | 376 | ADF64798.1 | Ni(II)/Co(II) efflux transporter permease subunit NcrC |
| 228_plasmid_AA831 | *Phytobacter diazotrophicus* | PD-PT4 | 2 | ncrB | contig_2 | 104463 | 104729 | - | nickel-sensing transcriptional rep | plus | STRESS | METAL | NICKEL | NICKEL | EXACTX | 89 | 89 | 100 | 100 | 89 | ABF61435.1 | nickel-sensing transcriptional repressor NcrB |
| 228_plasmid_AA831 | *Phytobacter diazotrophicus* | PD-PT4 | 2 | ncrA | contig_2 | 104838 | 106133 | - | Metal Resistance | plus | STRESS | METAL | NICKEL | NICKEL | EXACTX | 432 | 432 | 100 | 100 | 432 | ABF61434.1 | Metal Resistance |
| 228_plasmid_AA831 | *Phytobacter diazotrophicus* | PD-PT4 | 2 | arsR | contig_2 | 165223 | 165573 | + | As(III)-sensing metalloregulatory | plus | STRESS | METAL | ARSENIC | ARSENIC | BLASTX | 117 | 117 | 100 | 95,73 | 117 | AAB09624.1 | As(III)-sensing metalloregulatory transcriptional repressor ArsR |
| 228_plasmid_AA831 | *Phytobacter diazotrophicus* | PD-PT4 | 2 | arsD | contig_2 | 165624 | 165983 | + | arsenite efflux transporter metall | plus | STRESS | METAL | ARSENIC | ARSENITE | BLASTX | 120 | 120 | 100 | 90,83 | 120 | AAB09625.1 | arsenite efflux transporter metallochaperone ArsD |
| 228_plasmid_AA831 | *Phytobacter diazotrophicus* | PD-PT4 | 2 | arsC | contig_2 | 169107 | 169526 | + | glutaredoxin-dependent arsenate | plus | STRESS | METAL | ARSENIC | ARSENATE | BLASTX | 140 | 141 | 99,29 | 93,57 | 140 | AAB09628.1 | glutaredoxin-dependent arsenate reductase |
| 228_plasmid_AA831 | *Phytobacter diazotrophicus* | PD-PT4 | 2 | mcr-10.1 | contig_2 | 176867 | 178483 | - | phosphoethanolamine--lipid A tra | core | AMR | AMR | COLISTIN | COLISTIN | ALLELEX | 539 | 539 | 100 | 100 | 539 | WP_023332837. | phosphoethanolamine--lipid A transferase MCR-10.1 |
| 248_chromosome | *Phytobacter diazotrophicus* | Pu-PT4c | | arsR | 1 | 2547880 | 2548227 | + | As(III)-sensing metalloregulatory | plus | STRESS | METAL | ARSENIC | ARSENIC | BLASTX | 116 | 116 | 100 | 90,52 | 116 | AET17094.1 | As(III)-sensing metalloregulatory transcriptional repressor ArsR |
| 248_chromosome | *Phytobacter diazotrophicus* | Pu-PT4c | | arsC | 1 | 2549585 | 2550007 | + | glutaredoxin-dependent arsenate | plus | STRESS | METAL | ARSENIC | ARSENATE | BLASTX | 141 | 141 | 100 | 94,33 | 141 | BAA24824.1 | glutaredoxin-dependent arsenate reductase |
| 248_chromosome | *Phytobacter diazotrophicus* | Pu-PT4c | | oqxA | 1 | 3232591 | 3233763 | + | multidrug efflux RND transporter | core | AMR | AMR | PHENICOL/QUINOL | PHENICOL/QUINOL | BLASTX | 391 | 391 | 100 | 90,54 | 391 | WP_002914189. | multidrug efflux RND transporter periplasmic adaptor subunit Oqx |
| 248_chromosome | *Phytobacter diazotrophicus* | Pu-PT4c | | oqxB | 1 | 3233790 | 3236939 | + | multidrug efflux RND transporter | core | AMR | AMR | PHENICOL/QUINOL | PHENICOL/QUINOL | BLASTX | 1050 | 1050 | 100 | 97,05 | 1050 | WP_004174783. | multidrug efflux RND transporter permease subunit OqxB5 |
| 248_chromosome | *Phytobacter diazotrophicus* | Pu-PT4c | | fieF | 1 | 5460137 | 5461012 | - | CDF family cation-efflux transpor | plus | STRESS | METAL | NA | NA | BLASTX | 292 | 300 | 97,33 | 88,01 | 292 | BAE77395.1 | CDF family cation-efflux transporter FieF |
| 248_plasmid_3 | *Phytobacter diazotrophicus* | Pu-PT4c | 41 | arsC | 3 | 12805 | 13227 | - | glutaredoxin-dependent arsenate | plus | STRESS | METAL | ARSENIC | ARSENATE | BLASTX | 141 | 141 | 100 | 99,29 | 141 | AAB09628.1 | glutaredoxin-dependent arsenate reductase |
| 248_plasmid_3 | *Phytobacter diazotrophicus* | Pu-PT4c | 41 | arsB | 3 | 13243 | 14529 | - | arsenite efflux transporter memb | plus | STRESS | METAL | ARSENIC | ARSENITE | BLASTX | 429 | 429 | 100 | 98,14 | 429 | BAA24823.1 | arsenite efflux transporter membrane subunit ArsB |
| 248_plasmid_3 | *Phytobacter diazotrophicus* | Pu-PT4c | 41 | arsA | 3 | 14581 | 16329 | - | arsenite efflux transporter ATPas | plus | STRESS | METAL | ARSENIC | ARSENITE | BLASTX | 583 | 583 | 100 | 99,14 | 583 | AAB09626.1 | arsenite efflux transporter ATPase subunit ArsA |
| 248_plasmid_3 | *Phytobacter diazotrophicus* | Pu-PT4c | 41 | arsD | 3 | 16350 | 16709 | - | arsenite efflux transporter metall | plus | STRESS | METAL | ARSENIC | ARSENITE | BLASTX | 120 | 120 | 100 | 98,33 | 120 | AAB09625.1 | arsenite efflux transporter metallochaperone ArsD |
| 248_plasmid_3 | *Phytobacter diazotrophicus* | Pu-PT4c | 41 | arsR | 3 | 16760 | 17110 | - | As(III)-sensing metalloregulatory | plus | STRESS | METAL | ARSENIC | ARSENIC | EXACTX | 117 | 117 | 100 | 100 | 117 | AAB09624.1 | As(III)-sensing metalloregulatory transcriptional repressor ArsR |
| 248_plasmid_3 | *Phytobacter diazotrophicus* | Pu-PT4c | 41 | merR | 3 | 22285 | 22716 | - | mercury resistance transcriptiona | plus | STRESS | METAL | MERCURY | MERCURY | BLASTX | 144 | 144 | 100 | 94,44 | 144 | AAC38229.1 | mercury resistance transcriptional regulator MerR |
| 248_plasmid_3 | *Phytobacter diazotrophicus* | Pu-PT4c | 41 | merT | 3 | 22788 | 23135 | + | mercuric transport protein MerT | plus | STRESS | METAL | MERCURY | MERCURY | BLASTX | 116 | 116 | 100 | 93,97 | 116 | AAA98222.1 | mercuric transport protein MerT |
| 248_plasmid_3 | *Phytobacter diazotrophicus* | Pu-PT4c | 41 | merP | 3 | 23154 | 23423 | + | mercury resistance system peripl | plus | STRESS | METAL | MERCURY | MERCURY | BLASTX | 90 | 91 | 98,9 | 93,33 | 90 | AAA98223.1 | mercury resistance system periplasmic binding protein MerP |
| 248_plasmid_3 | *Phytobacter diazotrophicus* | Pu-PT4c | 41 | merF | 3 | 23432 | 23674 | + | mercury resistance system trans | plus | STRESS | METAL | MERCURY | MERCURY | EXACTX | 81 | 81 | 100 | 100 | 81 | ABA25986.1 | mercury resistance system transport protein MerF |
| 248_plasmid_3 | *Phytobacter diazotrophicus* | Pu-PT4c | 41 | merD | 3 | 25337 | 25699 | + | mercury resistance co-regulator | plus | STRESS | METAL | MERCURY | MERCURY | BLASTX | 121 | 121 | 100 | 98,35 | 121 | AAC38221.1 | mercury resistance co-regulator MerD |
| 248_plasmid_3 | *Phytobacter diazotrophicus* | Pu-PT4c | 41 | merE | 3 | 25699 | 25932 | + | broad-spectrum mercury transpo | plus | STRESS | METAL | MERCURY | MERCURY | EXACTX | 78 | 78 | 100 | 100 | 78 | AAC38236.1 | broad-spectrum mercury transporter MerE |
| 248_plasmid_AA831 | *Phytobacter diazotrophicus* | Pu-PT4c | 2 | merR | 2 | 33674 | 34105 | - | mercury resistance transcriptiona | plus | STRESS | METAL | MERCURY | MERCURY | BLASTX | 144 | 144 | 100 | 94,44 | 144 | AAC38229.1 | mercury resistance transcriptional regulator MerR |
| 248_plasmid_AA831 | *Phytobacter diazotrophicus* | Pu-PT4c | 2 | merT | 2 | 34177 | 34524 | + | mercuric transport protein MerT | plus | STRESS | METAL | MERCURY | MERCURY | BLASTX | 116 | 116 | 100 | 93,97 | 116 | AAA98222.1 | mercuric transport protein MerT |
| 248_plasmid_AA831 | *Phytobacter diazotrophicus* | Pu-PT4c | 2 | merP | 2 | 34543 | 34812 | + | mercury resistance system peripl | plus | STRESS | METAL | MERCURY | MERCURY | BLASTX | 90 | 91 | 98,9 | 93,33 | 90 | AAA98223.1 | mercury resistance system periplasmic binding protein MerP |
| 248_plasmid_AA831 | *Phytobacter diazotrophicus* | Pu-PT4c | 2 | merF | 2 | 34821 | 35063 | + | mercury resistance system trans | plus | STRESS | METAL | MERCURY | MERCURY | EXACTX | 81 | 81 | 100 | 100 | 81 | ABA25986.1 | mercury resistance system transport protein MerF |
| 248_plasmid_AA831 | *Phytobacter diazotrophicus* | Pu-PT4c | 2 | merD | 2 | 36726 | 37088 | + | mercury resistance co-regulator | plus | STRESS | METAL | MERCURY | MERCURY | BLASTX | 121 | 121 | 100 | 98,35 | 121 | AAC38221.1 | mercury resistance co-regulator MerD |
| 248_plasmid_AA831 | *Phytobacter diazotrophicus* | Pu-PT4c | 2 | merE | 2 | 37088 | 37321 | + | broad-spectrum mercury transpo | plus | STRESS | METAL | MERCURY | MERCURY | EXACTX | 78 | 78 | 100 | 100 | 78 | AAC38236.1 | broad-spectrum mercury transporter MerE |
| 248_plasmid_AA831 | *Phytobacter diazotrophicus* | Pu-PT4c | 2 | merE | 2 | 45165 | 45398 | - | broad-spectrum mercury transpo | plus | STRESS | METAL | MERCURY | MERCURY | EXACTX | 78 | 78 | 100 | 100 | 78 | AAC38236.1 | broad-spectrum mercury transporter MerE |
| 248_plasmid_AA831 | *Phytobacter diazotrophicus* | Pu-PT4c | 2 | merD | 2 | 45398 | 45760 | - | mercury resistance co-regulator | plus | STRESS | METAL | MERCURY | MERCURY | BLASTX | 121 | 121 | 100 | 98,35 | 121 | AAC38221.1 | mercury resistance co-regulator MerD |
| 248_plasmid_AA831 | *Phytobacter diazotrophicus* | Pu-PT4c | 2 | merF | 2 | 47423 | 47665 | - | mercury resistance system trans | plus | STRESS | METAL | MERCURY | MERCURY | EXACTX | 81 | 81 | 100 | 100 | 81 | ABA25986.1 | mercury resistance system transport protein MerF |
| 248_plasmid_AA831 | *Phytobacter diazotrophicus* | Pu-PT4c | 2 | merP | 2 | 47674 | 47943 | - | mercury resistance system peripl | plus | STRESS | METAL | MERCURY | MERCURY | BLASTX | 90 | 91 | 98,9 | 93,33 | 90 | AAA98223.1 | mercury resistance system periplasmic binding protein MerP |
| 248_plasmid_AA831 | *Phytobacter diazotrophicus* | Pu-PT4c | 2 | merT | 2 | 47962 | 48309 | - | mercuric transport protein MerT | plus | STRESS | METAL | MERCURY | MERCURY | BLASTX | 116 | 116 | 100 | 93,97 | 116 | AAA98222.1 | mercuric transport protein MerT |
| 248_plasmid_AA831 | *Phytobacter diazotrophicus* | Pu-PT4c | 2 | merR | 2 | 48381 | 48812 | + | mercury resistance transcriptiona | plus | STRESS | METAL | MERCURY | MERCURY | BLASTX | 144 | 144 | 100 | 94,44 | 144 | AAC38229.1 | mercury resistance transcriptional regulator MerR |
| 248_plasmid_AA831 | *Phytobacter diazotrophicus* | Pu-PT4c | 2 | arsR | 2 | 88072 | 88422 | + | As(III)-sensing metalloregulatory | plus | STRESS | METAL | ARSENIC | ARSENIC | EXACTX | 117 | 117 | 100 | 100 | 117 | AAB09624.1 | As(III)-sensing metalloregulatory transcriptional repressor ArsR |
| 248_plasmid_AA831 | *Phytobacter diazotrophicus* | Pu-PT4c | 2 | arsD | 2 | 88473 | 88832 | + | arsenite efflux transporter metall | plus | STRESS | METAL | ARSENIC | ARSENITE | BLASTX | 120 | 120 | 100 | 98,33 | 120 | AAB09625.1 | arsenite efflux transporter metallochaperone ArsD |
| 248_plasmid_AA831 | *Phytobacter diazotrophicus* | Pu-PT4c | 2 | arsA | 2 | 88853 | 90601 | + | arsenite efflux transporter ATPas | plus | STRESS | METAL | ARSENIC | ARSENITE | BLASTX | 583 | 583 | 100 | 99,14 | 583 | AAB09626.1 | arsenite efflux transporter ATPase subunit ArsA |
| 248_plasmid_AA831 | *Phytobacter diazotrophicus* | Pu-PT4c | 2 | arsB | 2 | 90653 | 91939 | + | arsenite efflux transporter memb | plus | STRESS | METAL | ARSENIC | ARSENITE | BLASTX | 429 | 429 | 100 | 98,37 | 429 | BAA24823.1 | arsenite efflux transporter membrane subunit ArsB |
| 248_plasmid_AA831 | *Phytobacter diazotrophicus* | Pu-PT4c | 2 | arsC | 2 | 91955 | 92377 | + | glutaredoxin-dependent arsenate | plus | STRESS | METAL | ARSENIC | ARSENATE | BLASTX | 141 | 141 | 100 | 99,29 | 141 | AAB09628.1 | glutaredoxin-dependent arsenate reductase |
| 248_plasmid_AA831 | *Phytobacter diazotrophicus* | Pu-PT4c | 2 | pcoS | 2 | 100544 | 101941 | - | copper resistance membrane spa | plus | STRESS | METAL | COPPER | COPPER | BLASTX | 466 | 466 | 100 | 98,71 | 466 | CAA58530.1 | copper resistance membrane spanning protein PcoS |
| 248_plasmid_AA831 | *Phytobacter diazotrophicus* | Pu-PT4c | 2 | pcoR | 2 | 101941 | 102618 | - | copper response regulator trans | plus | STRESS | METAL | COPPER | COPPER | BLASTX | 226 | 226 | 100 | 99,56 | 226 | CAA58529.1 | copper response regulator transcription factor PcoR |
| 248_plasmid_AA831 | *Phytobacter diazotrophicus* | Pu-PT4c | 2 | pcoD | 2 | 102676 | 103602 | - | copper resistance inner membra | plus | STRESS | METAL | COPPER | COPPER | BLASTX | 309 | 309 | 100 | 99,68 | 309 | CAA58528.1 | copper resistance inner membrane protein PcoD |
| 248_plasmid_AA831 | *Phytobacter diazotrophicus* | Pu-PT4c | 2 | pcoC | 2 | 103610 | 103987 | - | copper resistance system metall | plus | STRESS | METAL | COPPER | COPPER | EXACTX | 126 | 126 | 100 | 100 | 126 | CAA58527.1 | copper resistance system metallochaperone PcoC |
| 248_plasmid_AA831 | *Phytobacter diazotrophicus* | Pu-PT4c | 2 | pcoB | 2 | 104030 | 104917 | - | copper-binding protein PcoB | plus | STRESS | METAL | COPPER | COPPER | EXACTX | 296 | 296 | 100 | 100 | 296 | CAA58526.1 | copper-binding protein PcoB |
| 248_plasmid_AA831 | *Phytobacter diazotrophicus* | Pu-PT4c | 2 | pcoA | 2 | 104926 | 106740 | - | multicopper oxidase PcoA | plus | STRESS | METAL | COPPER | COPPER | EXACTX | 605 | 605 | 100 | 100 | 605 | CAA58525.1 | multicopper oxidase PcoA |
| 248_plasmid_AA831 | *Phytobacter diazotrophicus* | Pu-PT4c | 2 | silP | 2 | 108725 | 111193 | - | Ag(+)-translocating P-type ATPas | plus | STRESS | METAL | SILVER | SILVER | BLASTX | 823 | 824 | 100 | 98,54 | 824 | AAD11750.1 | Ag(+)-translocating P-type ATPase SilP |
| 248_plasmid_AA831 | *Phytobacter diazotrophicus* | Pu-PT4c | 2 | silA | 2 | 111821 | 114964 | - | Cu(+)/Ag(+) efflux RND transport | plus | STRESS | METAL | COPPER/SILVER | COPPER/SILVER | BLASTX | 1048 | 1048 | 100 | 99,14 | 1048 | AAD11749.1 | Cu(+)/Ag(+) efflux RND transporter permease subunit SilA |
| 248_plasmid_AA831 | *Phytobacter diazotrophicus* | Pu-PT4c | 2 | silB | 2 | 114978 | 116267 | - | Cu(+)/Ag(+) efflux RND transport | plus | STRESS | METAL | COPPER/SILVER | COPPER/SILVER | BLASTX | 430 | 430 | 100 | 96,05 | 430 | AAD11748.1 | Cu(+)/Ag(+) efflux RND transporter periplasmic adaptor subunit Si |
| 248_plasmid_AA831 | *Phytobacter diazotrophicus* | Pu-PT4c | 2 | silF | 2 | 116384 | 116734 | - | Cu(+)/Ag(+) efflux RND transport | plus | STRESS | METAL | COPPER/SILVER | COPPER/SILVER | BLASTX | 117 | 117 | 100 | 96,58 | 117 | KGL71342.1 | Cu(+)/Ag(+) efflux RND transporter periplasmic metallochaperone |
| 248_plasmid_AA831 | *Phytobacter diazotrophicus* | Pu-PT4c | 2 | silC | 2 | 116767 | 118149 | - | Cu(+)/Ag(+) efflux RND transport | plus | STRESS | METAL | COPPER/SILVER | COPPER/SILVER | BLASTX | 461 | 461 | 100 | 96,96 | 461 | SPD-PT96884.1 | Cu(+)/Ag(+) efflux RND transporter outer membrane channel SilC |
| 248_plasmid_AA831 | *Phytobacter diazotrophicus* | Pu-PT4c | 2 | silR | 2 | 118338 | 119015 | + | copper/silver response regulator | plus | STRESS | METAL | COPPER/SILVER | COPPER/SILVER | BLASTX | 226 | 226 | 100 | 97,79 | 226 | SPD-PT96883.1 | copper/silver response regulator transcription factor SilR |
| 248_plasmid_AA831 | *Phytobacter diazotrophicus* | Pu-PT4c | 2 | silS | 2 | 119011 | 120465 | + | copper/silver sensor histidine kin | plus | STRESS | METAL | COPPER/SILVER | COPPER/SILVER | BLASTX | 485 | 491 | 98,78 | 98,14 | 485 | SPD-PT96882.1 | copper/silver sensor histidine kinase SilS |
| 290_chromosome | *Phytobacter diazotrophicus* | PD-PT3 | | oqxB | S11611_KC:i:24930804 | 20808 | 23957 | - | multidrug efflux RND transporter | core | AMR | AMR | PHENICOL/QUINOL | PHENICOL/QUINOL | BLASTX | 1050 | 1050 | 100 | 97,05 | 1050 | WP_004174783. | multidrug efflux RND transporter permease subunit OqxB5 |
| 290_chromosome | *Phytobacter diazotrophicus* | PD-PT3 | | oqxA | S11611_KC:i:24930804 | 23984 | 25156 | - | multidrug efflux RND transporter | core | AMR | AMR | PHENICOL/QUINOL | PHENICOL/QUINOL | BLASTX | 391 | 391 | 100 | 90,54 | 391 | WP_002914189. | multidrug efflux RND transporter periplasmic adaptor subunit Oqx |
| 290_chromosome | *Phytobacter diazotrophicus* | PD-PT3 | | clpK | S12163_KC:i:25566070 | 154260 | 157106 | + | heat shock survival AAA family A | plus | STRESS | HEAT | NA | NA | BLASTX | 949 | 949 | 100 | 95,57 | 949 | ASF80763.1 | heat shock survival AAA family ATPase ClpK |
| 290_chromosome | *Phytobacter diazotrophicus* | PD-PT3 | | shsP | S12163_KC:i:25566070 | 160493 | 160867 | + | small heat shock protein sHSP20 | plus | STRESS | HEAT | NA | NA | PARTIALX | 125 | 152 | 82,24 | 95,2 | 125 | ASF80771.1 | small heat shock protein sHSP20-GI |
| 290_chromosome | *Phytobacter diazotrophicus* | PD-PT3 | | yfdX1 | S12163_KC:i:25566070 | 160972 | 161883 | + | heat resistance protein YfdX1 | plus | STRESS | HEAT | NA | NA | BLASTX | 304 | 304 | 100 | 96,71 | 304 | APX31172.1 | heat resistance protein YfdX1 |
| 290_chromosome | *Phytobacter diazotrophicus* | PD-PT3 | | yfdX2 | S12163_KC:i:25566070 | 161989 | 162873 | + | heat resistance protein YfdX2 | plus | STRESS | HEAT | NA | NA | BLASTX | 295 | 295 | 100 | 92,54 | 295 | ASF80766.1 | heat resistance protein YfdX2 |
| 290_chromosome | *Phytobacter diazotrophicus* | PD-PT3 | | hdeD-GI | S12163_KC:i:25566070 | 162973 | 163581 | + | heat resistance membrane protei | plus | STRESS | HEAT | NA | NA | BLASTX | 203 | 203 | 100 | 91,13 | 203 | APX31174.1 | heat resistance membrane protein HdeD-GI |

| | | | | | | | | | | | | | | | | | | | | | | |
|---|---|---|---|---|---|---|---|---|---|---|---|---|---|---|---|---|---|---|---|---|---|---|
| 290_chromosome | *Phytobacter diazotrophicus* | PD-PT3 | | trxLHR | S12163_KC:i:25566070 | 164799 | 165236 | + | heat resistance system thioredox | plus | STRESS | HEAT | NA | NA | BLASTX | 146 | 146 | 100 | 94,52 | 146 | APX31176.1 | heat resistance system thioredoxin Trx-GI |
| 290_chromosome | *Phytobacter diazotrophicus* | PD-PT3 | | kefB-GI | S12163_KC:i:25566070 | 165243 | 166952 | + | heat resistance system K+/H+ an | plus | STRESS | HEAT | NA | NA | BLASTX | 570 | 571 | 99,82 | 89,82 | 570 | APX31177.1 | heat resistance system K+/H+ antiporter KefB-GI |
| 290_chromosome | *Phytobacter diazotrophicus* | PD-PT3 | | psi-GI | S12163_KC:i:25566070 | 166955 | 167449 | + | heat resistance protein PsiE-GI | plus | STRESS | HEAT | NA | NA | BLASTX | 165 | 165 | 100 | 92,12 | 165 | APX31178.1 | heat resistance protein PsiE-GI |
| 290_chromosome | *Phytobacter diazotrophicus* | PD-PT3 | | fieF | S12563_KC:i:13790816 | 63613 | 64488 | - | CDF family cation-efflux transpor | plus | STRESS | METAL | NA | NA | BLASTX | 292 | 300 | 97,33 | 88,01 | 292 | BAE77395.1 | CDF family cation-efflux transporter FieF |
| 290_chromosome | *Phytobacter diazotrophicus* | PD-PT3 | | terD | S12715_KC:i:3740838 | 6851 | 7426 | - | tellurium resistance membrane pr | plus | STRESS | METAL | TELLURIUM | TELLURIUM | BLASTX | 192 | 192 | 100 | 95,31 | 192 | AAA98292.1 | tellurium resistance membrane protein TerD |
| 290_chromosome | *Phytobacter diazotrophicus* | PD-PT3 | | terZ | S12715_KC:i:3740838 | 10176 | 10754 | - | tellurium resistance-associated p | plus | STRESS | METAL | TELLURIUM | TELLURIUM | BLASTX | 193 | 193 | 100 | 92,23 | 193 | AAA86846.1 | tellurium resistance-associated protein TerZ |
| 290_chromosome | *Phytobacter diazotrophicus* | PD-PT3 | | arsR | S402355_KC:i:975278 | 7959 | 8306 | + | As(III)-sensing metalloregulatory | plus | STRESS | METAL | ARSENIC | ARSENIC | BLASTX | 116 | 116 | 100 | 90,52 | 116 | AET17094.1 | As(III)-sensing metalloregulatory transcriptional repressor ArsR |
| 290_chromosome | *Phytobacter diazotrophicus* | PD-PT3 | | arsC | S7605_KC:i:996597 | 52 | 474 | + | glutaredoxin-dependent arsenate | plus | STRESS | METAL | ARSENIC | ARSENATE | BLASTX | 141 | 141 | 100 | 94,33 | 141 | BAA24824.1 | glutaredoxin-dependent arsenate reductase |
| 290_plasmid_0 | *Phytobacter diazotrophicus* | PD-PT3 | 2 | arsC | S1173_KC:i:437845 | 2689 | 3111 | - | glutaredoxin-dependent arsenate | plus | STRESS | METAL | ARSENIC | ARSENATE | BLASTX | 141 | 141 | 100 | 99,29 | 141 | AAB09628.1 | glutaredoxin-dependent arsenate reductase |
| 290_plasmid_0 | *Phytobacter diazotrophicus* | PD-PT3 | 2 | arsB | S12653_KC:i:12591761 | 33 | 1319 | - | arsenite efflux transporter membr | plus | STRESS | METAL | ARSENIC | ARSENITE | BLASTX | 429 | 429 | 100 | 98,37 | 429 | BAA24823.1 | arsenite efflux transporter membrane subunit ArsB |
| 290_plasmid_0 | *Phytobacter diazotrophicus* | PD-PT3 | 2 | arsA | S12653_KC:i:12591761 | 1371 | 3119 | - | arsenite efflux transporter ATPase | plus | STRESS | METAL | ARSENIC | ARSENITE | BLASTX | 583 | 583 | 100 | 98,97 | 583 | AAB09626.1 | arsenite efflux transporter ATPase subunit ArsA |
| 290_plasmid_0 | *Phytobacter diazotrophicus* | PD-PT3 | 2 | arsD | S12653_KC:i:12591761 | 3140 | 3499 | - | arsenite efflux transporter metallo | plus | STRESS | METAL | ARSENIC | ARSENITE | BLASTX | 120 | 120 | 100 | 98,33 | 120 | AAB09625.1 | arsenite efflux transporter metallochaperone ArsD |
| 290_plasmid_0 | *Phytobacter diazotrophicus* | PD-PT3 | 2 | arsR | S12653_KC:i:12591761 | 3550 | 3900 | - | As(III)-sensing metalloregulatory | plus | STRESS | METAL | ARSENIC | ARSENIC | EXACTX | 117 | 117 | 100 | 100 | 117 | AAB09624.1 | As(III)-sensing metalloregulatory transcriptional repressor ArsR |
| 290_plasmid_0 | *Phytobacter diazotrophicus* | PD-PT3 | 2 | silS | S12653_KC:i:12591761 | 48339 | 49808 | - | copper/silver sensor histidine kina | plus | STRESS | METAL | COPPER/SILVER | COPPER/SILVER | BLASTX | 490 | 491 | 99,8 | 98,98 | 490 | SPD-PT96882.1 | copper/silver sensor histidine kinase SilS |
| 290_plasmid_0 | *Phytobacter diazotrophicus* | PD-PT3 | 2 | silR | S12653_KC:i:12591761 | 49804 | 50481 | - | copper/silver response regulator | plus | STRESS | METAL | COPPER/SILVER | COPPER/SILVER | BLASTX | 226 | 226 | 100 | 97,79 | 226 | SPD-PT96883.1 | copper/silver response regulator transcription factor SilR |
| 290_plasmid_0 | *Phytobacter diazotrophicus* | PD-PT3 | 2 | silC | S12653_KC:i:12591761 | 50671 | 52053 | + | Cu(+)/Ag(+) efflux RND transport | plus | STRESS | METAL | COPPER/SILVER | COPPER/SILVER | BLASTX | 461 | 461 | 100 | 96,75 | 461 | SPD-PT96884.1 | Cu(+)/Ag(+) efflux RND transporter outer membrane channel SilC |
| 290_plasmid_0 | *Phytobacter diazotrophicus* | PD-PT3 | 2 | silF | S12653_KC:i:12591761 | 52086 | 52436 | + | Cu(+)/Ag(+) efflux RND transport | plus | STRESS | METAL | COPPER/SILVER | COPPER/SILVER | BLASTX | 117 | 117 | 100 | 96,58 | 117 | KGL71342.1 | Cu(+)/Ag(+) efflux RND transporter periplasmic metallochaperone |
| 290_plasmid_0 | *Phytobacter diazotrophicus* | PD-PT3 | 2 | silB | S12653_KC:i:12591761 | 52553 | 53842 | + | Cu(+)/Ag(+) efflux RND transport | plus | STRESS | METAL | COPPER/SILVER | COPPER/SILVER | BLASTX | 430 | 430 | 100 | 96,05 | 430 | AAD11748.1 | Cu(+)/Ag(+) efflux RND transporter periplasmic adaptor subunit Si |
| 290_plasmid_0 | *Phytobacter diazotrophicus* | PD-PT3 | 2 | silA | S12653_KC:i:12591761 | 53856 | 56999 | + | Cu(+)/Ag(+) efflux RND transport | plus | STRESS | METAL | COPPER/SILVER | COPPER/SILVER | BLASTX | 1048 | 1048 | 100 | 99,14 | 1048 | AAD11749.1 | Cu(+)/Ag(+) efflux RND transporter permease subunit SilA |
| 290_plasmid_0 | *Phytobacter diazotrophicus* | PD-PT3 | 2 | silP | S12653_KC:i:12591761 | 57627 | 60095 | + | Ag(+)-translocating P-type ATPas | plus | STRESS | METAL | SILVER | SILVER | BLASTX | 823 | 824 | 100 | 97,21 | 824 | AAD11750.1 | Ag(+)-translocating P-type ATPase SilP |
| 290_plasmid_0 | *Phytobacter diazotrophicus* | PD-PT3 | 2 | pcoA | S12653_KC:i:12591761 | 62080 | 63894 | + | multicopper oxidase PcoA | plus | STRESS | METAL | COPPER | COPPER | EXACTX | 605 | 605 | 100 | 100 | 605 | CAA58525.1 | multicopper oxidase PcoA |
| 290_plasmid_0 | *Phytobacter diazotrophicus* | PD-PT3 | 2 | pcoB | S12653_KC:i:12591761 | 63903 | 64790 | + | copper-binding protein PcoB | plus | STRESS | METAL | COPPER | COPPER | BLASTX | 296 | 296 | 100 | 99,66 | 296 | CAA58526.1 | copper-binding protein PcoB |
| 290_plasmid_0 | *Phytobacter diazotrophicus* | PD-PT3 | 2 | pcoC | S12653_KC:i:12591761 | 64833 | 65210 | + | copper resistance system metallo | plus | STRESS | METAL | COPPER | COPPER | EXACTX | 126 | 126 | 100 | 100 | 126 | CAA58527.1 | copper resistance system metallochaperone PcoC |
| 290_plasmid_0 | *Phytobacter diazotrophicus* | PD-PT3 | 2 | pcoD | S12653_KC:i:12591761 | 65218 | 66144 | + | copper resistance inner membran | plus | STRESS | METAL | COPPER | COPPER | EXACTX | 309 | 309 | 100 | 100 | 309 | CAA58528.1 | copper resistance inner membrane protein PcoD |
| 290_plasmid_0 | *Phytobacter diazotrophicus* | PD-PT3 | 2 | pcoR | S12653_KC:i:12591761 | 66202 | 66879 | + | copper response regulator transc | plus | STRESS | METAL | COPPER | COPPER | EXACTX | 226 | 226 | 100 | 100 | 226 | CAA58529.1 | copper response regulator transcription factor PcoR |
| 290_plasmid_0 | *Phytobacter diazotrophicus* | PD-PT3 | 2 | pcoS | S12653_KC:i:12591761 | 66879 | 68276 | + | copper resistance membrane spa | plus | STRESS | METAL | COPPER | COPPER | BLASTX | 466 | 466 | 100 | 98,71 | 466 | CAA58530.1 | copper resistance membrane spanning protein PcoS |
| 290_plasmid_0 | *Phytobacter diazotrophicus* | PD-PT3 | 2 | merR | S12745_KC:i:3470684 | 122 | 553 | - | mercury resistance transcriptiona | plus | STRESS | METAL | MERCURY | MERCURY | BLASTX | 144 | 144 | 100 | 94,44 | 144 | AAC38229.1 | mercury resistance transcriptional regulator MerR |
| 290_plasmid_0 | *Phytobacter diazotrophicus* | PD-PT3 | 2 | merT | S12745_KC:i:3470684 | 625 | 972 | + | mercuric transport protein MerT | plus | STRESS | METAL | MERCURY | MERCURY | BLASTX | 116 | 116 | 100 | 93,97 | 116 | AAA98222.1 | mercuric transport protein MerT |
| 290_plasmid_0 | *Phytobacter diazotrophicus* | PD-PT3 | 2 | merP | S12745_KC:i:3470684 | 991 | 1260 | + | mercury resistance system peripl | plus | STRESS | METAL | MERCURY | MERCURY | BLASTX | 90 | 91 | 98,9 | 93,33 | 90 | AAA98223.1 | mercury resistance system periplasmic binding protein MerP |
| 290_plasmid_0 | *Phytobacter diazotrophicus* | PD-PT3 | 2 | merF | S12745_KC:i:3470684 | 1269 | 1511 | + | mercury resistance system transp | plus | STRESS | METAL | MERCURY | MERCURY | EXACTX | 81 | 81 | 100 | 100 | 81 | ABA25986.1 | mercury resistance system transport protein MerF |
| 290_plasmid_0 | *Phytobacter diazotrophicus* | PD-PT3 | 2 | merD | S12745_KC:i:3470684 | 3174 | 3536 | + | mercury resistance co-regulator M | plus | STRESS | METAL | MERCURY | MERCURY | BLASTX | 121 | 121 | 100 | 98,35 | 121 | AAC38221.1 | mercury resistance co-regulator MerD |
| 290_plasmid_0 | *Phytobacter diazotrophicus* | PD-PT3 | 2 | merE | S12745_KC:i:3470684 | 3536 | 3769 | + | broad-spectrum mercury transpor | plus | STRESS | METAL | MERCURY | MERCURY | BLASTX | 78 | 78 | 100 | 98,72 | 78 | AAC38236.1 | broad-spectrum mercury transporter MerE |
| 296_chromosome | *Phytobacter diazotrophicus* | PD-PT3 | | merE | contig_1 | 540497 | 540730 | - | broad-spectrum mercury transpor | plus | STRESS | METAL | MERCURY | MERCURY | BLASTX | 78 | 78 | 100 | 98,72 | 78 | AAC38236.1 | broad-spectrum mercury transporter MerE |
| 296_chromosome | *Phytobacter diazotrophicus* | PD-PT3 | | merD | contig_1 | 540730 | 541092 | - | mercury resistance co-regulator M | plus | STRESS | METAL | MERCURY | MERCURY | BLASTX | 121 | 121 | 100 | 98,35 | 121 | AAC38221.1 | mercury resistance co-regulator MerD |
| 296_chromosome | *Phytobacter diazotrophicus* | PD-PT3 | | merF | contig_1 | 542755 | 542997 | - | mercury resistance system transp | plus | STRESS | METAL | MERCURY | MERCURY | EXACTX | 81 | 81 | 100 | 100 | 81 | ABA25986.1 | mercury resistance system transport protein MerF |
| 296_chromosome | *Phytobacter diazotrophicus* | PD-PT3 | | merP | contig_1 | 543006 | 543275 | - | mercury resistance system peripl | plus | STRESS | METAL | MERCURY | MERCURY | BLASTX | 90 | 91 | 98,9 | 93,33 | 90 | AAA98223.1 | mercury resistance system periplasmic binding protein MerP |
| 296_chromosome | *Phytobacter diazotrophicus* | PD-PT3 | | merT | contig_1 | 543294 | 543641 | - | mercuric transport protein MerT | plus | STRESS | METAL | MERCURY | MERCURY | BLASTX | 116 | 116 | 100 | 93,97 | 116 | AAA98222.1 | mercuric transport protein MerT |
| 296_chromosome | *Phytobacter diazotrophicus* | PD-PT3 | | merR | contig_1 | 543713 | 544144 | + | mercury resistance transcriptiona | plus | STRESS | METAL | MERCURY | MERCURY | BLASTX | 144 | 144 | 100 | 94,44 | 144 | AAC38229.1 | mercury resistance transcriptional regulator MerR |
| 296_chromosome | *Phytobacter diazotrophicus* | PD-PT3 | | clpK | contig_1 | 1036168 | 1039014 | + | heat shock survival AAA family AT | plus | STRESS | HEAT | NA | NA | BLASTX | 949 | 949 | 100 | 95,57 | 949 | ASF80763.1 | heat shock survival AAA family ATPase ClpK |
| 296_chromosome | *Phytobacter diazotrophicus* | PD-PT3 | | shsP | contig_1 | 1042401 | 1042775 | + | small heat shock protein sHSP20 | plus | STRESS | HEAT | NA | NA | PARTIALX | 125 | 152 | 82,24 | 95,2 | 125 | ASF80771.1 | small heat shock protein sHSP20-GI |
| 296_chromosome | *Phytobacter diazotrophicus* | PD-PT3 | | yfdX1 | contig_1 | 1042880 | 1043791 | + | heat resistance protein YfdX1 | plus | STRESS | HEAT | NA | NA | BLASTX | 304 | 304 | 100 | 96,71 | 304 | APX31172.1 | heat resistance protein YfdX1 |
| 296_chromosome | *Phytobacter diazotrophicus* | PD-PT3 | | yfdX2 | contig_1 | 1043897 | 1044781 | + | heat resistance protein YfdX2 | plus | STRESS | HEAT | NA | NA | BLASTX | 295 | 295 | 100 | 92,54 | 295 | ASF80766.1 | heat resistance protein YfdX2 |
| 296_chromosome | *Phytobacter diazotrophicus* | PD-PT3 | | hdeD-GI | contig_1 | 1044881 | 1045489 | + | heat resistance membrane protei | plus | STRESS | HEAT | NA | NA | BLASTX | 203 | 203 | 100 | 91,13 | 203 | APX31174.1 | heat resistance membrane protein HdeD-GI |
| 296_chromosome | *Phytobacter diazotrophicus* | PD-PT3 | | trxLHR | contig_1 | 1046707 | 1047144 | + | heat resistance system thioredox | plus | STRESS | HEAT | NA | NA | BLASTX | 146 | 146 | 100 | 94,52 | 146 | APX31176.1 | heat resistance system thioredoxin Trx-GI |
| 296_chromosome | *Phytobacter diazotrophicus* | PD-PT3 | | kefB-GI | contig_1 | 1047151 | 1048860 | + | heat resistance system K+/H+ an | plus | STRESS | HEAT | NA | NA | BLASTX | 570 | 571 | 99,82 | 89,82 | 570 | APX31177.1 | heat resistance system K+/H+ antiporter KefB-GI |
| 296_chromosome | *Phytobacter diazotrophicus* | PD-PT3 | | psi-GI | contig_1 | 1048863 | 1049357 | + | heat resistance protein PsiE-GI | plus | STRESS | HEAT | NA | NA | BLASTX | 165 | 165 | 100 | 92,12 | 165 | APX31178.1 | heat resistance protein PsiE-GI |
| 296_chromosome | *Phytobacter diazotrophicus* | PD-PT3 | | arsR | contig_1 | 2543330 | 2543677 | + | As(III)-sensing metalloregulatory | plus | STRESS | METAL | ARSENIC | ARSENIC | BLASTX | 116 | 116 | 100 | 90,52 | 116 | AET17094.1 | As(III)-sensing metalloregulatory transcriptional repressor ArsR |
| 296_chromosome | *Phytobacter diazotrophicus* | PD-PT3 | | arsC | contig_1 | 2545035 | 2545457 | + | glutaredoxin-dependent arsenate | plus | STRESS | METAL | ARSENIC | ARSENATE | BLASTX | 141 | 141 | 100 | 94,33 | 141 | BAA24824.1 | glutaredoxin-dependent arsenate reductase |
| 296_chromosome | *Phytobacter diazotrophicus* | PD-PT3 | | oqxA | contig_1 | 3214474 | 3215646 | + | multidrug efflux RND transporter | core | AMR | AMR | PHENICOL/QUINOLO | PHENICOL/QUINOL | BLASTX | 391 | 391 | 100 | 90,54 | 391 | WP_002914189. | multidrug efflux RND transporter periplasmic adaptor subunit Oqx |
| 296_chromosome | *Phytobacter diazotrophicus* | PD-PT3 | | oqxB | contig_1 | 3215673 | 3218822 | + | multidrug efflux RND transporter | core | AMR | AMR | PHENICOL/QUINOLO | PHENICOL/QUINOL | BLASTX | 1050 | 1050 | 100 | 97,05 | 1050 | WP_004174783. | multidrug efflux RND transporter permease subunit OqxB5 |
| 296_chromosome | *Phytobacter diazotrophicus* | PD-PT3 | | terD | contig_1 | 4870423 | 4870998 | - | tellurium resistance membrane pr | plus | STRESS | METAL | TELLURIUM | TELLURIUM | BLASTX | 192 | 192 | 100 | 95,31 | 192 | AAA98292.1 | tellurium resistance membrane protein TerD |
| 296_chromosome | *Phytobacter diazotrophicus* | PD-PT3 | | terZ | contig_1 | 4873748 | 4874326 | - | tellurium resistance-associated p | plus | STRESS | METAL | TELLURIUM | TELLURIUM | BLASTX | 193 | 193 | 100 | 92,23 | 193 | AAA86846.1 | tellurium resistance-associated protein TerZ |
| 296_chromosome | *Phytobacter diazotrophicus* | PD-PT3 | | fieF | contig_1 | 5388346 | 5389221 | - | CDF family cation-efflux transpor | plus | STRESS | METAL | NA | NA | BLASTX | 292 | 300 | 97,33 | 88,01 | 292 | BAE77395.1 | CDF family cation-efflux transporter FieF |
| 296_plasmid_AA831_1 | *Phytobacter diazotrophicus* | PD-PT3 | 2 | silF | contig_2 | 1 | 333 | - | Cu(+)/Ag(+) efflux RND transport | plus | STRESS | METAL | COPPER/SILVER | COPPER/SILVER | BLASTX | 111 | 117 | 94,87 | 96,4 | 111 | KGL71342.1 | Cu(+)/Ag(+) efflux RND transporter periplasmic metallochaperone |
| 296_plasmid_AA831_1 | *Phytobacter diazotrophicus* | PD-PT3 | 2 | silC | contig_2 | 366 | 1748 | - | Cu(+)/Ag(+) efflux RND transport | plus | STRESS | METAL | COPPER/SILVER | COPPER/SILVER | BLASTX | 461 | 461 | 100 | 96,75 | 461 | SPD-PT96884.1 | Cu(+)/Ag(+) efflux RND transporter outer membrane channel SilC |
| 296_plasmid_AA831_1 | *Phytobacter diazotrophicus* | PD-PT3 | 2 | silR | contig_2 | 1938 | 2615 | + | copper/silver response regulator | plus | STRESS | METAL | COPPER/SILVER | COPPER/SILVER | BLASTX | 226 | 226 | 100 | 97,79 | 226 | SPD-PT96883.1 | copper/silver response regulator transcription factor SilR |
| 296_plasmid_AA831_1 | *Phytobacter diazotrophicus* | PD-PT3 | 2 | silS | contig_2 | 2611 | 4080 | + | copper/silver sensor histidine kina | plus | STRESS | METAL | COPPER/SILVER | COPPER/SILVER | BLASTX | 490 | 491 | 99,8 | 98,98 | 490 | SPD-PT96882.1 | copper/silver sensor histidine kinase SilS |
| 296_plasmid_AA831_1 | *Phytobacter diazotrophicus* | PD-PT3 | 2 | arsR | contig_2 | 48519 | 48869 | + | As(III)-sensing metalloregulatory | plus | STRESS | METAL | ARSENIC | ARSENIC | EXACTX | 117 | 117 | 100 | 100 | 117 | AAB09624.1 | As(III)-sensing metalloregulatory transcriptional repressor ArsR |
| 296_plasmid_AA831_1 | *Phytobacter diazotrophicus* | PD-PT3 | 2 | arsD | contig_2 | 48920 | 49279 | + | arsenite efflux transporter metallo | plus | STRESS | METAL | ARSENIC | ARSENITE | BLASTX | 120 | 120 | 100 | 98,33 | 120 | AAB09625.1 | arsenite efflux transporter metallochaperone ArsD |
| 296_plasmid_AA831_1 | *Phytobacter diazotrophicus* | PD-PT3 | 2 | arsA | contig_2 | 49300 | 51048 | + | arsenite efflux transporter ATPase | plus | STRESS | METAL | ARSENIC | ARSENITE | BLASTX | 583 | 583 | 100 | 98,97 | 583 | AAB09626.1 | arsenite efflux transporter ATPase subunit ArsA |
| 296_plasmid_AA831_1 | *Phytobacter diazotrophicus* | PD-PT3 | 2 | arsB | contig_2 | 51100 | 52386 | + | arsenite efflux transporter membr | plus | STRESS | METAL | ARSENIC | ARSENITE | BLASTX | 429 | 429 | 100 | 98,37 | 429 | BAA24823.1 | arsenite efflux transporter membrane subunit ArsB |
| 296_plasmid_AA831_1 | *Phytobacter diazotrophicus* | PD-PT3 | 2 | arsC | contig_2 | 52402 | 52824 | + | glutaredoxin-dependent arsenate | plus | STRESS | METAL | ARSENIC | ARSENATE | BLASTX | 141 | 141 | 100 | 99,29 | 141 | AAB09628.1 | glutaredoxin-dependent arsenate reductase |
| 296_plasmid_AA831_1 | *Phytobacter diazotrophicus* | PD-PT3 | 2 | merE | contig_2 | 60117 | 60350 | - | broad-spectrum mercury transpor | plus | STRESS | METAL | MERCURY | MERCURY | BLASTX | 78 | 78 | 100 | 98,72 | 78 | AAC38236.1 | broad-spectrum mercury transporter MerE |
| 296_plasmid_AA831_1 | *Phytobacter diazotrophicus* | PD-PT3 | 2 | merD | contig_2 | 60350 | 60712 | - | mercury resistance co-regulator M | plus | STRESS | METAL | MERCURY | MERCURY | BLASTX | 121 | 121 | 100 | 98,35 | 121 | AAC38221.1 | mercury resistance co-regulator MerD |
| 296_plasmid_AA831_1 | *Phytobacter diazotrophicus* | PD-PT3 | 2 | merF | contig_2 | 62375 | 62617 | - | mercury resistance system transp | plus | STRESS | METAL | MERCURY | MERCURY | EXACTX | 81 | 81 | 100 | 100 | 81 | ABA25986.1 | mercury resistance system transport protein MerF |
| 296_plasmid_AA831_1 | *Phytobacter diazotrophicus* | PD-PT3 | 2 | merP | contig_2 | 62626 | 62895 | - | mercury resistance system peripl | plus | STRESS | METAL | MERCURY | MERCURY | BLASTX | 90 | 91 | 98,9 | 93,33 | 90 | AAA98223.1 | mercury resistance system periplasmic binding protein MerP |
| 296_plasmid_AA831_1 | *Phytobacter diazotrophicus* | PD-PT3 | 2 | merT | contig_2 | 62914 | 63261 | - | mercuric transport protein MerT | plus | STRESS | METAL | MERCURY | MERCURY | BLASTX | 116 | 116 | 100 | 93,97 | 116 | AAA98222.1 | mercuric transport protein MerT |
| 296_plasmid_AA831_1 | *Phytobacter diazotrophicus* | PD-PT3 | 2 | merR | contig_2 | 63333 | 63764 | + | mercury resistance transcriptiona | plus | STRESS | METAL | MERCURY | MERCURY | BLASTX | 144 | 144 | 100 | 94,44 | 144 | AAC38229.1 | mercury resistance transcriptional regulator MerR |
| 296_plasmid_AA831_1 | *Phytobacter diazotrophicus* | PD-PT3 | 2 | merR | contig_2 | 73871 | 74302 | - | mercury resistance transcriptiona | plus | STRESS | METAL | MERCURY | MERCURY | BLASTX | 144 | 144 | 100 | 94,44 | 144 | AAC38229.1 | mercury resistance transcriptional regulator MerR |
| 296_plasmid_AA831_1 | *Phytobacter diazotrophicus* | PD-PT3 | 2 | merT | contig_2 | 74374 | 74721 | + | mercuric transport protein MerT | plus | STRESS | METAL | MERCURY | MERCURY | BLASTX | 116 | 116 | 100 | 93,97 | 116 | AAA98222.1 | mercuric transport protein MerT |
| 296_plasmid_AA831_1 | *Phytobacter diazotrophicus* | PD-PT3 | 2 | merP | contig_2 | 74740 | 75009 | + | mercury resistance system peripl | plus | STRESS | METAL | MERCURY | MERCURY | BLASTX | 90 | 91 | 98,9 | 93,33 | 90 | AAA98223.1 | mercury resistance system periplasmic binding protein MerP |
| 296_plasmid_AA831_1 | *Phytobacter diazotrophicus* | PD-PT3 | 2 | merF | contig_2 | 75018 | 75260 | + | mercury resistance system transp | plus | STRESS | METAL | MERCURY | MERCURY | EXACTX | 81 | 81 | 100 | 100 | 81 | ABA25986.1 | mercury resistance system transport protein MerF |
| 296_plasmid_AA831_1 | *Phytobacter diazotrophicus* | PD-PT3 | 2 | merD | contig_2 | 76923 | 77285 | + | mercury resistance co-regulator M | plus | STRESS | METAL | MERCURY | MERCURY | BLASTX | 121 | 121 | 100 | 98,35 | 121 | AAC38221.1 | mercury resistance co-regulator MerD |
| 296_plasmid_AA831_1 | *Phytobacter diazotrophicus* | PD-PT3 | 2 | merE | contig_2 | 77285 | 77518 | + | broad-spectrum mercury transpor | plus | STRESS | METAL | MERCURY | MERCURY | BLASTX | 78 | 78 | 100 | 98,72 | 78 | AAC38236.1 | broad-spectrum mercury transporter MerE |
| 296_plasmid_AA831_1 | *Phytobacter diazotrophicus* | PD-PT3 | 2 | pcoS | contig_2 | 107254 | 108651 | - | copper resistance membrane spa | plus | STRESS | METAL | COPPER | COPPER | BLASTX | 466 | 466 | 100 | 98,71 | 466 | CAA58530.1 | copper resistance membrane spanning protein PcoS |
| 296_plasmid_AA831_1 | *Phytobacter diazotrophicus* | PD-PT3 | 2 | pcoR | contig_2 | 108651 | 109328 | - | copper response regulator transc | plus | STRESS | METAL | COPPER | COPPER | EXACTX | 226 | 226 | 100 | 100 | 226 | CAA58529.1 | copper response regulator transcription factor PcoR |
| 296_plasmid_AA831_1 | *Phytobacter diazotrophicus* | PD-PT3 | 2 | pcoD | contig_2 | 109386 | 110312 | - | copper resistance inner membran | plus | STRESS | METAL | COPPER | COPPER | EXACTX | 309 | 309 | 100 | 100 | 309 | CAA58528.1 | copper resistance inner membrane protein PcoD |
| 296_plasmid_AA831_1 | *Phytobacter diazotrophicus* | PD-PT3 | 2 | pcoC | contig_2 | 110320 | 110697 | - | copper resistance system metallo | plus | STRESS | METAL | COPPER | COPPER | EXACTX | 126 | 126 | 100 | 100 | 126 | CAA58527.1 | copper resistance system metallochaperone PcoC |
| 296_plasmid_AA831_1 | *Phytobacter diazotrophicus* | PD-PT3 | 2 | pcoB | contig_2 | 110740 | 111627 | - | copper-binding protein PcoB | plus | STRESS | METAL | COPPER | COPPER | BLASTX | 296 | 296 | 100 | 99,66 | 296 | CAA58526.1 | copper-binding protein PcoB |
| 296_plasmid_AA831_1 | *Phytobacter diazotrophicus* | PD-PT3 | 2 | pcoA | contig_2 | 111636 | 113450 | - | multicopper oxidase PcoA | plus | STRESS | METAL | COPPER | COPPER | EXACTX | 605 | 605 | 100 | 100 | 605 | CAA58525.1 | multicopper oxidase PcoA |
| 296_plasmid_AA831_1 | *Phytobacter diazotrophicus* | PD-PT3 | 2 | silP | contig_2 | 115435 | 117903 | - | Ag(+)-translocating P-type ATPas | plus | STRESS | METAL | SILVER | SILVER | BLASTX | 823 | 824 | 100 | 97,21 | 824 | AAD11750.1 | Ag(+)-translocating P-type ATPase SilP |
| 296_plasmid_AA831_1 | *Phytobacter diazotrophicus* | PD-PT3 | 2 | silA | contig_2 | 118531 | 121674 | - | Cu(+)/Ag(+) efflux RND transport | plus | STRESS | METAL | COPPER/SILVER | COPPER/SILVER | BLASTX | 1048 | 1048 | 100 | 99,14 | 1048 | AAD11749.1 | Cu(+)/Ag(+) efflux RND transporter permease subunit SilA |
| 296_plasmid_AA831_1 | *Phytobacter diazotrophicus* | PD-PT3 | 2 | silB | contig_2 | 121688 | 122977 | - | Cu(+)/Ag(+) efflux RND transport | plus | STRESS | METAL | COPPER/SILVER | COPPER/SILVER | BLASTX | 430 | 430 | 100 | 96,05 | 430 | AAD11748.1 | Cu(+)/Ag(+) efflux RND transporter periplasmic adaptor subunit Si |
| 296_plasmid_AA831_1 | *Phytobacter diazotrophicus* | PD-PT3 | 2 | silF | contig_2 | 123094 | 123444 | - | Cu(+)/Ag(+) efflux RND transport | plus | STRESS | METAL | COPPER/SILVER | COPPER/SILVER | BLASTX | 117 | 117 | 100 | 96,58 | 117 | KGL71342.1 | Cu(+)/Ag(+) efflux RND transporter periplasmic metallochaperone |
| 296_plasmid_AA831_1 | *Phytobacter diazotrophicus* | PD-PT3 | 2 | silC | contig_2 | 123477 | 124859 | - | Cu(+)/Ag(+) efflux RND transport | plus | STRESS | METAL | COPPER/SILVER | COPPER/SILVER | BLASTX | 461 | 461 | 100 | 96,75 | 461 | SPD-PT96884.1 | Cu(+)/Ag(+) efflux RND transporter outer membrane channel SilC |
| 296_plasmid_AA831_1 | *Phytobacter diazotrophicus* | PD-PT3 | 2 | silR | contig_2 | 125049 | 125726 | + | copper/silver response regulator | plus | STRESS | METAL | COPPER/SILVER | COPPER/SILVER | BLASTX | 226 | 226 | 100 | 97,79 | 226 | SPD-PT96883.1 | copper/silver response regulator transcription factor SilR |
| 296_plasmid_AA831_1 | *Phytobacter diazotrophicus* | PD-PT3 | 2 | silS | contig_2 | 125722 | 127191 | + | copper/silver sensor histidine kina | plus | STRESS | METAL | COPPER/SILVER | COPPER/SILVER | BLASTX | 490 | 491 | 99,8 | 98,98 | 490 | SPD-PT96882.1 | copper/silver sensor histidine kinase SilS |
| 296_plasmid_AA831_2 | *Phytobacter diazotrophicus* | PD-PT3 | 2 | arsR | contig_3 | 5350 | 5700 | + | As(III)-sensing metalloregulatory | plus | STRESS | METAL | ARSENIC | ARSENIC | EXACTX | 117 | 117 | 100 | 100 | 117 | AAB09624.1 | As(III)-sensing metalloregulatory transcriptional repressor ArsR |
| 296_plasmid_AA831_2 | *Phytobacter diazotrophicus* | PD-PT3 | 2 | arsD | contig_3 | 5751 | 6110 | + | arsenite efflux transporter metallo | plus | STRESS | METAL | ARSENIC | ARSENITE | BLASTX | 120 | 120 | 100 | 98,33 | 120 | AAB09625.1 | arsenite efflux transporter metallochaperone ArsD |
| 296_plasmid_AA831_2 | *Phytobacter diazotrophicus* | PD-PT3 | 2 | arsA | contig_3 | 6131 | 7879 | + | arsenite efflux transporter ATPase | plus | STRESS | METAL | ARSENIC | ARSENITE | BLASTX | 583 | 583 | 100 | 98,97 | 583 | AAB09626.1 | arsenite efflux transporter ATPase subunit ArsA |
| 296_plasmid_AA831_2 | *Phytobacter diazotrophicus* | PD-PT3 | 2 | arsB | contig_3 | 7931 | 9217 | + | arsenite efflux transporter membr | plus | STRESS | METAL | ARSENIC | ARSENITE | BLASTX | 429 | 429 | 100 | 98,37 | 429 | BAA24823.1 | arsenite efflux transporter membrane subunit ArsB |

| | | | | | | | | | | | | | | | | | | | | | | |
|---|---|---|---|---|---|---|---|---|---|---|---|---|---|---|---|---|---|---|---|---|---|---|
| 296_plasmid_AA831_2 | *Phytobacter diazotrophicus* | PD-PT3 | 2 | arsC | contig_3 | 9233 | 9655 | + | glutaredoxin-dependent arsenate | plus | STRESS | METAL | ARSENIC | ARSENATE | BLASTX | 141 | 141 | 100 | 99,29 | 141 | AAB09628.1 | glutaredoxin-dependent arsenate reductase |
| 296_plasmid_AA831_2 | *Phytobacter diazotrophicus* | PD-PT3 | 2 | merE | contig_3 | 16948 | 17181 | - | broad-spectrum mercury transpo | plus | STRESS | METAL | MERCURY | MERCURY | BLASTX | 78 | 78 | 100 | 98,72 | 78 | AAC38236.1 | broad-spectrum mercury transporter MerE |
| 296_plasmid_AA831_2 | *Phytobacter diazotrophicus* | PD-PT3 | 2 | merD | contig_3 | 17181 | 17543 | - | mercury resistance co-regulator M | plus | STRESS | METAL | MERCURY | MERCURY | BLASTX | 121 | 121 | 100 | 98,35 | 121 | AAC38221.1 | mercury resistance co-regulator MerD |
| 296_plasmid_AA831_2 | *Phytobacter diazotrophicus* | PD-PT3 | 2 | merF | contig_3 | 19206 | 19448 | - | mercury resistance system transp | plus | STRESS | METAL | MERCURY | MERCURY | EXACTX | 81 | 81 | 100 | 100 | 81 | ABA25986.1 | mercury resistance system transport protein MerF |
| 296_plasmid_AA831_2 | *Phytobacter diazotrophicus* | PD-PT3 | 2 | merP | contig_3 | 19457 | 19726 | - | mercury resistance system peripl | plus | STRESS | METAL | MERCURY | MERCURY | BLASTX | 90 | 91 | 98,9 | 93,33 | 90 | AAA98223.1 | mercury resistance system periplasmic binding protein MerP |
| 296_plasmid_AA831_2 | *Phytobacter diazotrophicus* | PD-PT3 | 2 | merT | contig_3 | 19745 | 20092 | - | mercuric transport protein MerT | plus | STRESS | METAL | MERCURY | MERCURY | BLASTX | 116 | 116 | 100 | 93,97 | 116 | AAA98222.1 | mercuric transport protein MerT |
| 296_plasmid_AA831_2 | *Phytobacter diazotrophicus* | PD-PT3 | 2 | merR | contig_3 | 20164 | 20595 | + | mercury resistance transcriptiona | plus | STRESS | METAL | MERCURY | MERCURY | BLASTX | 144 | 144 | 100 | 94,44 | 144 | AAC38229.1 | mercury resistance transcriptional regulator MerR |
| 296_plasmid_AA831_2 | *Phytobacter diazotrophicus* | PD-PT3 | 2 | merR | contig_3 | 30699 | 31130 | - | mercury resistance transcriptiona | plus | STRESS | METAL | MERCURY | MERCURY | BLASTX | 144 | 144 | 100 | 94,44 | 144 | AAC38229.1 | mercury resistance transcriptional regulator MerR |
| 296_plasmid_AA831_2 | *Phytobacter diazotrophicus* | PD-PT3 | 2 | merT | contig_3 | 31202 | 31549 | + | mercuric transport protein MerT | plus | STRESS | METAL | MERCURY | MERCURY | BLASTX | 116 | 116 | 100 | 93,97 | 116 | AAA98222.1 | mercuric transport protein MerT |
| 296_plasmid_AA831_2 | *Phytobacter diazotrophicus* | PD-PT3 | 2 | merP | contig_3 | 31568 | 31837 | + | mercury resistance system peripl | plus | STRESS | METAL | MERCURY | MERCURY | BLASTX | 90 | 91 | 98,9 | 93,33 | 90 | AAA98223.1 | mercury resistance system periplasmic binding protein MerP |
| 296_plasmid_AA831_2 | *Phytobacter diazotrophicus* | PD-PT3 | 2 | merF | contig_3 | 31846 | 32088 | + | mercury resistance system transp | plus | STRESS | METAL | MERCURY | MERCURY | EXACTX | 81 | 81 | 100 | 100 | 81 | ABA25986.1 | mercury resistance system transport protein MerF |
| 296_plasmid_AA831_2 | *Phytobacter diazotrophicus* | PD-PT3 | 2 | merD | contig_3 | 33751 | 34113 | + | mercury resistance co-regulator M | plus | STRESS | METAL | MERCURY | MERCURY | BLASTX | 121 | 121 | 100 | 98,35 | 121 | AAC38221.1 | mercury resistance co-regulator MerD |
| 296_plasmid_AA831_2 | *Phytobacter diazotrophicus* | PD-PT3 | 2 | merE | contig_3 | 34113 | 34346 | + | broad-spectrum mercury transpo | plus | STRESS | METAL | MERCURY | MERCURY | BLASTX | 78 | 78 | 100 | 98,72 | 78 | AAC38236.1 | broad-spectrum mercury transporter MerE |
| 296_plasmid_AA831_2 | *Phytobacter diazotrophicus* | PD-PT3 | 2 | pcoS | contig_3 | 64083 | 65480 | - | copper resistance membrane spa | plus | STRESS | METAL | COPPER | COPPER | BLASTX | 466 | 466 | 100 | 98,71 | 466 | CAA58530.1 | copper resistance membrane spanning protein PcoS |
| 296_plasmid_AA831_2 | *Phytobacter diazotrophicus* | PD-PT3 | 2 | pcoR | contig_3 | 65480 | 66157 | - | copper response regulator transc | plus | STRESS | METAL | COPPER | COPPER | EXACTX | 226 | 226 | 100 | 100 | 226 | CAA58529.1 | copper response regulator transcription factor PcoR |
| 296_plasmid_AA831_2 | *Phytobacter diazotrophicus* | PD-PT3 | 2 | pcoD | contig_3 | 66215 | 67141 | - | copper resistance inner membran | plus | STRESS | METAL | COPPER | COPPER | EXACTX | 309 | 309 | 100 | 100 | 309 | CAA58528.1 | copper resistance inner membrane protein PcoD |
| 296_plasmid_AA831_2 | *Phytobacter diazotrophicus* | PD-PT3 | 2 | pcoC | contig_3 | 67149 | 67526 | - | copper resistance system metallo | plus | STRESS | METAL | COPPER | COPPER | EXACTX | 126 | 126 | 100 | 100 | 126 | CAA58527.1 | copper resistance system metallochaperone PcoC |
| 296_plasmid_AA831_2 | *Phytobacter diazotrophicus* | PD-PT3 | 2 | pcoB | contig_3 | 67569 | 68456 | - | copper-binding protein PcoB | plus | STRESS | METAL | COPPER | COPPER | BLASTX | 296 | 296 | 100 | 99,66 | 296 | CAA58526.1 | copper-binding protein PcoB |
| 296_plasmid_AA831_2 | *Phytobacter diazotrophicus* | PD-PT3 | 2 | pcoA | contig_3 | 68465 | 70279 | - | multicopper oxidase PcoA | plus | STRESS | METAL | COPPER | COPPER | EXACTX | 605 | 605 | 100 | 100 | 605 | CAA58525.1 | multicopper oxidase PcoA |
| 296_plasmid_AA831_2 | *Phytobacter diazotrophicus* | PD-PT3 | 2 | silP | contig_3 | 72264 | 74732 | - | Ag(+)-translocating P-type ATPas | plus | STRESS | METAL | SILVER | SILVER | BLASTX | 823 | 824 | 100 | 97,21 | 824 | AAD11750.1 | Ag(+)-translocating P-type ATPase SilP |
| 296_plasmid_AA831_2 | *Phytobacter diazotrophicus* | PD-PT3 | 2 | silA | contig_3 | 75360 | 78503 | - | Cu(+)/Ag(+) efflux RND transport | plus | STRESS | METAL | COPPER/SILVER | COPPER/SILVER | BLASTX | 1048 | 1048 | 100 | 99,14 | 1048 | AAD11749.1 | Cu(+)/Ag(+) efflux RND transporter permease subunit SilA |
| 296_plasmid_AA831_2 | *Phytobacter diazotrophicus* | PD-PT3 | 2 | silB | contig_3 | 78517 | 79806 | - | Cu(+)/Ag(+) efflux RND transport | plus | STRESS | METAL | COPPER/SILVER | COPPER/SILVER | BLASTX | 430 | 430 | 100 | 96,05 | 430 | AAD11748.1 | Cu(+)/Ag(+) efflux RND transporter periplasmic adaptor subunit Si |
| 296_plasmid_AA831_2 | *Phytobacter diazotrophicus* | PD-PT3 | 2 | silF | contig_3 | 79923 | 80273 | - | Cu(+)/Ag(+) efflux RND transport | plus | STRESS | METAL | COPPER/SILVER | COPPER/SILVER | BLASTX | 117 | 117 | 100 | 96,58 | 117 | KGL71342.1 | Cu(+)/Ag(+) efflux RND transporter periplasmic metallochaperone |
| 296_plasmid_AA831_2 | *Phytobacter diazotrophicus* | PD-PT3 | 2 | silC | contig_3 | 80306 | 81688 | - | Cu(+)/Ag(+) efflux RND transport | plus | STRESS | METAL | COPPER/SILVER | COPPER/SILVER | BLASTX | 461 | 461 | 100 | 96,75 | 461 | SPD-PT96884.1 | Cu(+)/Ag(+) efflux RND transporter outer membrane channel SilC |
| 296_plasmid_AA831_2 | *Phytobacter diazotrophicus* | PD-PT3 | 2 | silR | contig_3 | 81878 | 82555 | + | copper/silver response regulator | plus | STRESS | METAL | COPPER/SILVER | COPPER/SILVER | BLASTX | 226 | 226 | 100 | 97,79 | 226 | SPD-PT96883.1 | copper/silver response regulator transcription factor SilR |
| 296_plasmid_AA831_2 | *Phytobacter diazotrophicus* | PD-PT3 | 2 | silS | contig_3 | 82551 | 84020 | + | copper/silver sensor histidine kina | plus | STRESS | METAL | COPPER/SILVER | COPPER/SILVER | BLASTX | 490 | 491 | 99,8 | 98,98 | 490 | SPD-PT96882.1 | copper/silver sensor histidine kinase SilS |
| 3234_chromosome | *Phytobacter diazotrophicus* | PD-PT1 | | pcoS | S174804_KC:i:1985865 | 993 | 2390 | - | copper resistance membrane spa | plus | STRESS | METAL | COPPER | COPPER | BLASTX | 466 | 466 | 100 | 98,71 | 466 | CAA58530.1 | copper resistance membrane spanning protein PcoS |
| 3234_chromosome | *Phytobacter diazotrophicus* | PD-PT1 | | pcoR | S174804_KC:i:1985865 | 2390 | 3067 | - | copper response regulator transc | plus | STRESS | METAL | COPPER | COPPER | BLASTX | 226 | 226 | 100 | 99,56 | 226 | CAA58529.1 | copper response regulator transcription factor PcoR |
| 3234_chromosome | *Phytobacter diazotrophicus* | PD-PT1 | | pcoD | S174804_KC:i:1985865 | 3125 | 4051 | - | copper resistance inner membran | plus | STRESS | METAL | COPPER | COPPER | BLASTX | 309 | 309 | 100 | 99,68 | 309 | CAA58528.1 | copper resistance inner membrane protein PcoD |
| 3234_chromosome | *Phytobacter diazotrophicus* | PD-PT1 | | pcoC | S174804_KC:i:1985865 | 4059 | 4436 | - | copper resistance system metallo | plus | STRESS | METAL | COPPER | COPPER | EXACTX | 126 | 126 | 100 | 100 | 126 | CAA58527.1 | copper resistance system metallochaperone PcoC |
| 3234_chromosome | *Phytobacter diazotrophicus* | PD-PT1 | | pcoB | S174804_KC:i:1985865 | 4479 | 5366 | - | copper-binding protein PcoB | plus | STRESS | METAL | COPPER | COPPER | EXACTX | 296 | 296 | 100 | 100 | 296 | CAA58526.1 | copper-binding protein PcoB |
| 3234_chromosome | *Phytobacter diazotrophicus* | PD-PT1 | | pcoA | S174804_KC:i:1985865 | 5375 | 7189 | - | multicopper oxidase PcoA | plus | STRESS | METAL | COPPER | COPPER | EXACTX | 605 | 605 | 100 | 100 | 605 | CAA58525.1 | multicopper oxidase PcoA |
| 3234_chromosome | *Phytobacter diazotrophicus* | PD-PT1 | | silP | S174804_KC:i:1985865 | 9174 | 11642 | - | Ag(+)-translocating P-type ATPas | plus | STRESS | METAL | SILVER | SILVER | BLASTX | 823 | 824 | 100 | 98,3 | 824 | AAD11750.1 | Ag(+)-translocating P-type ATPase SilP |
| 3234_chromosome | *Phytobacter diazotrophicus* | PD-PT1 | | silA | S174804_KC:i:1985865 | 12270 | 15413 | - | Cu(+)/Ag(+) efflux RND transport | plus | STRESS | METAL | COPPER/SILVER | COPPER/SILVER | BLASTX | 1048 | 1048 | 100 | 99,33 | 1048 | AAD11749.1 | Cu(+)/Ag(+) efflux RND transporter permease subunit SilA |
| 3234_chromosome | *Phytobacter diazotrophicus* | PD-PT1 | | silB | S174804_KC:i:1985865 | 15427 | 16716 | - | Cu(+)/Ag(+) efflux RND transport | plus | STRESS | METAL | COPPER/SILVER | COPPER/SILVER | BLASTX | 430 | 430 | 100 | 96,28 | 430 | AAD11748.1 | Cu(+)/Ag(+) efflux RND transporter periplasmic adaptor subunit Si |
| 3234_chromosome | *Phytobacter diazotrophicus* | PD-PT1 | | silF | S174804_KC:i:1985865 | 16833 | 17183 | - | Cu(+)/Ag(+) efflux RND transport | plus | STRESS | METAL | COPPER/SILVER | COPPER/SILVER | BLASTX | 117 | 117 | 100 | 96,58 | 117 | KGL71342.1 | Cu(+)/Ag(+) efflux RND transporter periplasmic metallochaperone |
| 3234_chromosome | *Phytobacter diazotrophicus* | PD-PT1 | | silC | S174804_KC:i:1985865 | 17216 | 18598 | - | Cu(+)/Ag(+) efflux RND transport | plus | STRESS | METAL | COPPER/SILVER | COPPER/SILVER | BLASTX | 461 | 461 | 100 | 96,96 | 461 | SPD-PT96884.1 | Cu(+)/Ag(+) efflux RND transporter outer membrane channel SilC |
| 3234_chromosome | *Phytobacter diazotrophicus* | PD-PT1 | | silR | S174804_KC:i:1985865 | 18788 | 19465 | + | copper/silver response regulator | plus | STRESS | METAL | COPPER/SILVER | COPPER/SILVER | BLASTX | 226 | 226 | 100 | 97,79 | 226 | SPD-PT96883.1 | copper/silver response regulator transcription factor SilR |
| 3234_chromosome | *Phytobacter diazotrophicus* | PD-PT1 | | silS | S174804_KC:i:1985865 | 19461 | 20930 | + | copper/silver sensor histidine kina | plus | STRESS | METAL | COPPER/SILVER | COPPER/SILVER | BLASTX | 490 | 491 | 99,8 | 98,78 | 490 | SPD-PT96882.1 | copper/silver sensor histidine kinase SilS |
| 3234_chromosome | *Phytobacter diazotrophicus* | PD-PT1 | | arsC | S175576_KC:i:5279953 | 41372 | 41794 | + | glutaredoxin-dependent arsenate | plus | STRESS | METAL | ARSENIC | ARSENATE | BLASTX | 141 | 141 | 100 | 92,2 | 141 | BAA24824.1 | glutaredoxin-dependent arsenate reductase |
| 3234_chromosome | *Phytobacter diazotrophicus* | PD-PT1 | | fieF | S4395_KC:i:15593067 | 63674 | 64549 | - | CDF family cation-efflux transpor | plus | STRESS | METAL | NA | NA | BLASTX | 292 | 300 | 97,33 | 88,36 | 292 | BAE77395.1 | CDF family cation-efflux transporter FieF |
| 3234_chromosome | *Phytobacter diazotrophicus* | PD-PT1 | | oqxB | S4733_KC:i:1002961 | 3691 | 6840 | - | multidrug efflux RND transporter | core | AMR | AMR | PHENICOL/QUINOLO | PHENICOL/QUINOL | BLASTX | 1050 | 1050 | 100 | 97,05 | 1050 | WP_004174783. | multidrug efflux RND transporter permease subunit OqxB5 |
| 3234_chromosome | *Phytobacter diazotrophicus* | PD-PT1 | | oqxA | S4733_KC:i:1002961 | 6867 | 8039 | - | multidrug efflux RND transporter | core | AMR | AMR | PHENICOL/QUINOLO | PHENICOL/QUINOL | BLASTX | 391 | 391 | 100 | 90,54 | 391 | WP_002914189. | multidrug efflux RND transporter periplasmic adaptor subunit Oqx |
| 3234_plasmid_0 | *Phytobacter diazotrophicus* | PD-PT1 | 1 | sul1 | S170429_KC:i:1037946 | 719 | 1555 | - | sulfonamide-resistant dihydropter | core | AMR | AMR | SULFONAMIDE | SULFONAMIDE | EXACTX | 279 | 279 | 100 | 100 | 279 | WP_000259031. | sulfonamide-resistant dihydropteroate synthase Sul1 |
| 3234_plasmid_0 | *Phytobacter diazotrophicus* | PD-PT1 | 1 | qacEdelta1 | S170429_KC:i:1037946 | 1552 | 1896 | - | quaternary ammonium compound | core | STRESS | BIOCIDE | QUATERNARY AMM | QUATERNARY AMM | ALLELEX | 115 | 115 | 100 | 100 | 115 | WP_000679427. | quaternary ammonium compound efflux SMR transporter QacE de |
| 3234_plasmid_0 | *Phytobacter diazotrophicus* | PD-PT1 | 1 | ere(A) | S170429_KC:i:1037946 | 2082 | 3119 | - | EreA family erythromycin esteras | core | AMR | AMR | MACROLIDE | ERYTHROMYCIN | PARTIALX | 346 | 408 | 84,8 | 100 | 346 | WP_021566672. | EreA family erythromycin esterase |
| 3234_plasmid_0 | *Phytobacter diazotrophicus* | PD-PT1 | 1 | arr | S170429_KC:i:1037946 | 4003 | 4413 | - | NAD(+)--rifampin ADP-ribosyltran | core | AMR | AMR | RIFAMYCIN | RIFAMYCIN | EXACTX | 137 | 137 | 100 | 100 | 137 | WP_012695486. | NAD(+)--rifampin ADP-ribosyltransferase |
| 3234_plasmid_0 | *Phytobacter diazotrophicus* | PD-PT1 | 1 | aac(3)-IIg | S170429_KC:i:1037946 | 4544 | 5350 | - | aminoglycoside N-acetyltransfera | core | AMR | AMR | AMINOGLYCOSIDE | GENTAMICIN | EXACTX | 269 | 269 | 100 | 100 | 269 | WP_012695485. | aminoglycoside N-acetyltransferase AAC(3)-IIg |
| 3234_plasmid_0 | *Phytobacter diazotrophicus* | PD-PT1 | 1 | aac(6')-IIc | S170429_KC:i:1037946 | 7438 | 8016 | - | aminoglycoside N-acetyltransfera | core | AMR | AMR | AMINOGLYCOSIDE | GENTAMICIN/KANA | EXACTX | 193 | 193 | 100 | 100 | 193 | WP_012695484. | aminoglycoside N-acetyltransferase AAC(6')-IIc |
| 3234_plasmid_0 | *Phytobacter diazotrophicus* | PD-PT1 | 1 | blaSHV-12 | S172902_KC:i:453114 | 150 | 1007 | + | extended-spectrum class A beta-l | core | AMR | AMR | BETA-LACTAM | CEFIDEROCOL/CEP | ALLELEX | 286 | 286 | 100 | 100 | 286 | WP_002904004. | extended-spectrum class A beta-lactamase SHV-12 |
| 3234_plasmid_0 | *Phytobacter diazotrophicus* | PD-PT1 | 1 | merE | S2377_KC:i:2524963 | 4388 | 4621 | - | broad-spectrum mercury transpo | plus | STRESS | METAL | MERCURY | MERCURY | BLASTX | 78 | 78 | 100 | 96,15 | 78 | AAC38236.1 | broad-spectrum mercury transporter MerE |
| 3234_plasmid_0 | *Phytobacter diazotrophicus* | PD-PT1 | 1 | merD | S2377_KC:i:2524963 | 4621 | 4983 | - | mercury resistance co-regulator M | plus | STRESS | METAL | MERCURY | MERCURY | BLASTX | 121 | 121 | 100 | 90,08 | 121 | AAC38221.1 | mercury resistance co-regulator MerD |
| 3234_plasmid_0 | *Phytobacter diazotrophicus* | PD-PT1 | 1 | merA | S2377_KC:i:2524963 | 5004 | 6686 | - | mercury(II) reductase | plus | STRESS | METAL | MERCURY | MERCURY | BLASTX | 561 | 561 | 100 | 93,05 | 561 | ACU65296.1 | mercury(II) reductase |
| 3234_plasmid_0 | *Phytobacter diazotrophicus* | PD-PT1 | 1 | merT | S2377_KC:i:2524963 | 7472 | 7816 | - | mercuric transport protein MerT | plus | STRESS | METAL | MERCURY | MERCURY | BLASTX | 115 | 116 | 99,14 | 99,13 | 115 | CAA70196.1 | mercuric transport protein MerT |
| 3234_plasmid_0 | *Phytobacter diazotrophicus* | PD-PT1 | 1 | merR | S2377_KC:i:2524963 | 7906 | 8331 | + | mercury resistance transcriptiona | plus | STRESS | METAL | MERCURY | MERCURY | BLASTX | 142 | 144 | 98,61 | 92,96 | 142 | CAA77320.1 | mercury resistance transcriptional regulator MerR |
| 3234_plasmid_0 | *Phytobacter diazotrophicus* | PD-PT1 | 1 | blaTEM-1 | S2377_KC:i:2524963 | 14930 | 15787 | - | broad-spectrum class A beta-lacta | core | AMR | AMR | BETA-LACTAM | BETA-LACTAM | ALLELEX | 286 | 286 | 100 | 100 | 286 | WP_000027057. | broad-spectrum class A beta-lactamase TEM-1 |
| 335_chromosome | *Phytobacter diazotrophicus* | PD-PT6 | | clpK | contig_1 | 195031 | 197817 | - | heat shock survival AAA family AT | plus | STRESS | HEAT | NA | NA | BLASTX | 929 | 949 | 97,89 | 99,25 | 929 | ASF80763.1 | heat shock survival AAA family ATPase ClpK |
| 335_chromosome | *Phytobacter diazotrophicus* | PD-PT6 | | hsp20 | contig_1 | 197926 | 198492 | - | small heat shock protein sHSP20 | plus | STRESS | HEAT | NA | NA | EXACTX | 189 | 189 | 100 | 100 | 189 | CDY80020.1 | small heat shock protein sHSP20 |
| 335_chromosome | *Phytobacter diazotrophicus* | PD-PT6 | | arsC | contig_1 | 1133885 | 1134307 | + | glutaredoxin-dependent arsenate | plus | STRESS | METAL | ARSENIC | ARSENATE | BLASTX | 141 | 141 | 100 | 92,2 | 141 | BAA24824.1 | glutaredoxin-dependent arsenate reductase |
| 335_chromosome | *Phytobacter diazotrophicus* | PD-PT6 | | oqxA | contig_1 | 1829837 | 1831009 | + | multidrug efflux RND transporter | core | AMR | AMR | PHENICOL/QUINOLO | PHENICOL/QUINOL | BLASTX | 391 | 391 | 100 | 90,79 | 391 | WP_002914189. | multidrug efflux RND transporter periplasmic adaptor subunit Oqx |
| 335_chromosome | *Phytobacter diazotrophicus* | PD-PT6 | | oqxB | contig_1 | 1831036 | 1834185 | + | multidrug efflux RND transporter | core | AMR | AMR | PHENICOL/QUINOLO | PHENICOL/QUINOL | BLASTX | 1050 | 1050 | 100 | 97,05 | 1050 | WP_004174783. | multidrug efflux RND transporter permease subunit OqxB5 |
| 335_chromosome | *Phytobacter diazotrophicus* | PD-PT6 | | fieF | contig_1 | 4089425 | 4090300 | - | CDF family cation-efflux transpor | plus | STRESS | METAL | NA | NA | BLASTX | 292 | 300 | 97,33 | 88,36 | 292 | BAE77395.1 | CDF family cation-efflux transporter FieF |
| 335_plasmid_AA831 | *Phytobacter diazotrophicus* | PD-PT6 | 2 | arsR | contig_2 | 13216 | 13566 | + | As(III)-sensing metalloregulatory | plus | STRESS | METAL | ARSENIC | ARSENIC | EXACTX | 117 | 117 | 100 | 100 | 117 | AAB09624.1 | As(III)-sensing metalloregulatory transcriptional repressor ArsR |
| 335_plasmid_AA831 | *Phytobacter diazotrophicus* | PD-PT6 | 2 | arsD | contig_2 | 13617 | 13976 | + | arsenite efflux transporter metallo | plus | STRESS | METAL | ARSENIC | ARSENITE | BLASTX | 120 | 120 | 100 | 98,33 | 120 | AAB09625.1 | arsenite efflux transporter metallochaperone ArsD |
| 335_plasmid_AA831 | *Phytobacter diazotrophicus* | PD-PT6 | 2 | arsA | contig_2 | 13997 | 15745 | + | arsenite efflux transporter ATPase | plus | STRESS | METAL | ARSENIC | ARSENITE | BLASTX | 583 | 583 | 100 | 99,14 | 583 | AAB09626.1 | arsenite efflux transporter ATPase subunit ArsA |
| 335_plasmid_AA831 | *Phytobacter diazotrophicus* | PD-PT6 | 2 | arsB | contig_2 | 15797 | 17083 | + | arsenite efflux transporter membr | plus | STRESS | METAL | ARSENIC | ARSENITE | BLASTX | 429 | 429 | 100 | 98,37 | 429 | BAA24823.1 | arsenite efflux transporter membrane subunit ArsB |
| 335_plasmid_AA831 | *Phytobacter diazotrophicus* | PD-PT6 | 2 | arsC | contig_2 | 17099 | 17521 | + | glutaredoxin-dependent arsenate | plus | STRESS | METAL | ARSENIC | ARSENATE | BLASTX | 141 | 141 | 100 | 99,29 | 141 | AAB09628.1 | glutaredoxin-dependent arsenate reductase |
| 335_plasmid_AA831 | *Phytobacter diazotrophicus* | PD-PT6 | 2 | ncrA | contig_2 | 66122 | 67417 | + | Metal Resistance | plus | STRESS | METAL | NICKEL | NICKEL | BLASTX | 432 | 432 | 100 | 99,77 | 432 | ABF61434.1 | Metal Resistance |
| 335_plasmid_AA831 | *Phytobacter diazotrophicus* | PD-PT6 | 2 | ncrB | contig_2 | 67526 | 67792 | + | nickel-sensing transcriptional rep | plus | STRESS | METAL | NICKEL | NICKEL | EXACTX | 89 | 89 | 100 | 100 | 89 | ABF61435.1 | nickel-sensing transcriptional repressor NcrB |
| 335_plasmid_AA831 | *Phytobacter diazotrophicus* | PD-PT6 | 2 | ncrC | contig_2 | 67808 | 68935 | + | Ni(II)/Co(II) efflux transporter perm | plus | STRESS | METAL | COPPER/NICKEL | COPPER/NICKEL | EXACTX | 376 | 376 | 100 | 100 | 376 | ADF64798.1 | Ni(II)/Co(II) efflux transporter permease subunit NcrC |
| 335_plasmid_AA831 | *Phytobacter diazotrophicus* | PD-PT6 | 2 | ncrY | contig_2 | 69100 | 69519 | + | nickel resistance OB fold protein | plus | STRESS | METAL | NICKEL | NICKEL | EXACTX | 140 | 140 | 100 | 100 | 140 | ABF61437.1 | nickel resistance OB fold protein NcrY |
| 335_plasmid_AA831 | *Phytobacter diazotrophicus* | PD-PT6 | 2 | silS | contig_2 | 99030 | 100499 | - | copper/silver sensor histidine kina | plus | STRESS | METAL | COPPER/SILVER | COPPER/SILVER | BLASTX | 490 | 491 | 99,8 | 98,98 | 490 | SPD-PT96882.1 | copper/silver sensor histidine kinase SilS |
| 335_plasmid_AA831 | *Phytobacter diazotrophicus* | PD-PT6 | 2 | silR | contig_2 | 100495 | 101172 | - | copper/silver response regulator | plus | STRESS | METAL | COPPER/SILVER | COPPER/SILVER | BLASTX | 226 | 226 | 100 | 97,79 | 226 | SPD-PT96883.1 | copper/silver response regulator transcription factor SilR |
| 335_plasmid_AA831 | *Phytobacter diazotrophicus* | PD-PT6 | 2 | silC | contig_2 | 101362 | 102744 | + | Cu(+)/Ag(+) efflux RND transport | plus | STRESS | METAL | COPPER/SILVER | COPPER/SILVER | BLASTX | 461 | 461 | 100 | 96,96 | 461 | SPD-PT96884.1 | Cu(+)/Ag(+) efflux RND transporter outer membrane channel SilC |
| 335_plasmid_AA831 | *Phytobacter diazotrophicus* | PD-PT6 | 2 | silF | contig_2 | 102777 | 103127 | + | Cu(+)/Ag(+) efflux RND transport | plus | STRESS | METAL | COPPER/SILVER | COPPER/SILVER | BLASTX | 117 | 117 | 100 | 96,58 | 117 | KGL71342.1 | Cu(+)/Ag(+) efflux RND transporter periplasmic metallochaperone |
| 335_plasmid_AA831 | *Phytobacter diazotrophicus* | PD-PT6 | 2 | silB | contig_2 | 103244 | 104533 | + | Cu(+)/Ag(+) efflux RND transport | plus | STRESS | METAL | COPPER/SILVER | COPPER/SILVER | BLASTX | 430 | 430 | 100 | 96,05 | 430 | AAD11748.1 | Cu(+)/Ag(+) efflux RND transporter periplasmic adaptor subunit Si |
| 335_plasmid_AA831 | *Phytobacter diazotrophicus* | PD-PT6 | 2 | silA | contig_2 | 104547 | 107690 | + | Cu(+)/Ag(+) efflux RND transport | plus | STRESS | METAL | COPPER/SILVER | COPPER/SILVER | BLASTX | 1048 | 1048 | 100 | 99,14 | 1048 | AAD11749.1 | Cu(+)/Ag(+) efflux RND transporter permease subunit SilA |
| 335_plasmid_AA831 | *Phytobacter diazotrophicus* | PD-PT6 | 2 | silP | contig_2 | 108318 | 110786 | + | Ag(+)-translocating P-type ATPas | plus | STRESS | METAL | SILVER | SILVER | BLASTX | 823 | 824 | 100 | 97,21 | 824 | AAD11750.1 | Ag(+)-translocating P-type ATPase SilP |
| 335_plasmid_AA831 | *Phytobacter diazotrophicus* | PD-PT6 | 2 | pcoA | contig_2 | 112771 | 114585 | + | multicopper oxidase PcoA | plus | STRESS | METAL | COPPER | COPPER | EXACTX | 605 | 605 | 100 | 100 | 605 | CAA58525.1 | multicopper oxidase PcoA |
| 335_plasmid_AA831 | *Phytobacter diazotrophicus* | PD-PT6 | 2 | pcoB | contig_2 | 114594 | 115481 | + | copper-binding protein PcoB | plus | STRESS | METAL | COPPER | COPPER | BLASTX | 296 | 296 | 100 | 99,66 | 296 | CAA58526.1 | copper-binding protein PcoB |
| 335_plasmid_AA831 | *Phytobacter diazotrophicus* | PD-PT6 | 2 | pcoC | contig_2 | 115524 | 115901 | + | copper resistance system metallo | plus | STRESS | METAL | COPPER | COPPER | EXACTX | 126 | 126 | 100 | 100 | 126 | CAA58527.1 | copper resistance system metallochaperone PcoC |
| 335_plasmid_AA831 | *Phytobacter diazotrophicus* | PD-PT6 | 2 | pcoD | contig_2 | 115909 | 116835 | + | copper resistance inner membran | plus | STRESS | METAL | COPPER | COPPER | EXACTX | 309 | 309 | 100 | 100 | 309 | CAA58528.1 | copper resistance inner membrane protein PcoD |
| 335_plasmid_AA831 | *Phytobacter diazotrophicus* | PD-PT6 | 2 | pcoR | contig_2 | 116893 | 117570 | + | copper response regulator transc | plus | STRESS | METAL | COPPER | COPPER | EXACTX | 226 | 226 | 100 | 100 | 226 | CAA58529.1 | copper response regulator transcription factor PcoR |
| 335_plasmid_AA831 | *Phytobacter diazotrophicus* | PD-PT6 | 2 | pcoS | contig_2 | 117570 | 118967 | + | copper resistance membrane spa | plus | STRESS | METAL | COPPER | COPPER | BLASTX | 466 | 466 | 100 | 98,71 | 466 | CAA58530.1 | copper resistance membrane spanning protein PcoS |
| 386_chromosome | *Phytobacter diazotrophicus* | | | arsC | contig_1 | 2481934 | 2482356 | + | glutaredoxin-dependent arsenate | plus | STRESS | METAL | ARSENIC | ARSENATE | BLASTX | 141 | 141 | 100 | 92,2 | 141 | BAA24824.1 | glutaredoxin-dependent arsenate reductase |
| 386_chromosome | *Phytobacter diazotrophicus* | | | oqxA | contig_1 | 3036252 | 3037424 | + | multidrug efflux RND transporter | core | AMR | AMR | PHENICOL/QUINOLO | PHENICOL/QUINOL | BLASTX | 391 | 391 | 100 | 90,79 | 391 | WP_002914189. | multidrug efflux RND transporter periplasmic adaptor subunit Oqx |
| 386_chromosome | *Phytobacter diazotrophicus* | | | oqxB | contig_1 | 3037451 | 3040600 | + | multidrug efflux RND transporter | core | AMR | AMR | PHENICOL/QUINOLO | PHENICOL/QUINOL | BLASTX | 1050 | 1050 | 100 | 97,05 | 1050 | WP_004174783. | multidrug efflux RND transporter permease subunit OqxB5 |
| 386_chromosome | *Phytobacter diazotrophicus* | | | fieF | contig_1 | 5267677 | 5268552 | - | CDF family cation-efflux transpor | plus | STRESS | METAL | NA | NA | BLASTX | 292 | 300 | 97,33 | 88,36 | 292 | BAE77395.1 | CDF family cation-efflux transporter FieF |
| 386_plasmid_AA831 | *Phytobacter diazotrophicus* | | 2 | merE | contig_2 | 8528 | 8761 | - | broad-spectrum mercury transpo | plus | STRESS | METAL | MERCURY | MERCURY | EXACTX | 78 | 78 | 100 | 100 | 78 | AAC38236.1 | broad-spectrum mercury transporter MerE |
| 386_plasmid_AA831 | *Phytobacter diazotrophicus* | | 2 | merD | contig_2 | 8761 | 9123 | - | mercury resistance co-regulator M | plus | STRESS | METAL | MERCURY | MERCURY | BLASTX | 121 | 121 | 100 | 98,35 | 121 | AAC38221.1 | mercury resistance co-regulator MerD |
| 386_plasmid_AA831 | *Phytobacter diazotrophicus* | | 2 | merF | contig_2 | 10786 | 11028 | - | mercury resistance system transp | plus | STRESS | METAL | MERCURY | MERCURY | EXACTX | 81 | 81 | 100 | 100 | 81 | ABA25986.1 | mercury resistance system transport protein MerF |

| | | | | | | | | | | | | | | | | | | | | | | |
|---|---|---|---|---|---|---|---|---|---|---|---|---|---|---|---|---|---|---|---|---|---|---|
| 386_plasmid_AA831 | *Phytobacter diazotrophicus* | | 2 | merP | contig_2 | 11037 | 11306 | - | mercury resistance system peripl | plus | STRESS | METAL | MERCURY | MERCURY | BLASTX | 90 | 91 | 98,9 | 93,33 | 90 | AAA98223.1 | mercury resistance system periplasmic binding protein MerP |
| 386_plasmid_AA831 | *Phytobacter diazotrophicus* | | 2 | merT | contig_2 | 11325 | 11672 | - | mercuric transport protein MerT | plus | STRESS | METAL | MERCURY | MERCURY | BLASTX | 116 | 116 | 100 | 93,97 | 116 | AAA98222.1 | mercuric transport protein MerT |
| 386_plasmid_AA831 | *Phytobacter diazotrophicus* | | 2 | merR | contig_2 | 11744 | 12175 | + | mercury resistance transcriptiona | plus | STRESS | METAL | MERCURY | MERCURY | BLASTX | 144 | 144 | 100 | 94,44 | 144 | AAC38229.1 | mercury resistance transcriptional regulator MerR |
| 386_plasmid_AA831 | *Phytobacter diazotrophicus* | | 2 | pcoS | contig_2 | 43317 | 44714 | - | copper resistance membrane spa | plus | STRESS | METAL | COPPER | COPPER | BLASTX | 466 | 466 | 100 | 98,71 | 466 | CAA58530.1 | copper resistance membrane spanning protein PcoS |
| 386_plasmid_AA831 | *Phytobacter diazotrophicus* | | 2 | pcoR | contig_2 | 44714 | 45391 | - | copper response regulator transc | plus | STRESS | METAL | COPPER | COPPER | EXACTX | 226 | 226 | 100 | 100 | 226 | CAA58529.1 | copper response regulator transcription factor PcoR |
| 386_plasmid_AA831 | *Phytobacter diazotrophicus* | | 2 | pcoD | contig_2 | 45449 | 46375 | - | copper resistance inner membrar | plus | STRESS | METAL | COPPER | COPPER | EXACTX | 309 | 309 | 100 | 100 | 309 | CAA58528.1 | copper resistance inner membrane protein PcoD |
| 386_plasmid_AA831 | *Phytobacter diazotrophicus* | | 2 | pcoC | contig_2 | 46383 | 46760 | - | copper resistance system metallc | plus | STRESS | METAL | COPPER | COPPER | EXACTX | 126 | 126 | 100 | 100 | 126 | CAA58527.1 | copper resistance system metallochaperone PcoC |
| 386_plasmid_AA831 | *Phytobacter diazotrophicus* | | 2 | pcoB | contig_2 | 46803 | 47690 | - | copper-binding protein PcoB | plus | STRESS | METAL | COPPER | COPPER | BLASTX | 296 | 296 | 100 | 99,66 | 296 | CAA58526.1 | copper-binding protein PcoB |
| 386_plasmid_AA831 | *Phytobacter diazotrophicus* | | 2 | pcoA | contig_2 | 47699 | 49513 | - | multicopper oxidase PcoA | plus | STRESS | METAL | COPPER | COPPER | EXACTX | 605 | 605 | 100 | 100 | 605 | CAA58525.1 | multicopper oxidase PcoA |
| 386_plasmid_AA831 | *Phytobacter diazotrophicus* | | 2 | silP | contig_2 | 51498 | 53966 | - | Ag(+)-translocating P-type ATPas | plus | STRESS | METAL | SILVER | SILVER | BLASTX | 823 | 824 | 100 | 97,21 | 824 | AAD11750.1 | Ag(+)-translocating P-type ATPase SilP |
| 386_plasmid_AA831 | *Phytobacter diazotrophicus* | | 2 | silA | contig_2 | 54594 | 57737 | - | Cu(+)/Ag(+) efflux RND transport | plus | STRESS | METAL | COPPER/SILVER | COPPER/SILVER | BLASTX | 1048 | 1048 | 100 | 99,14 | 1048 | AAD11749.1 | Cu(+)/Ag(+) efflux RND transporter permease subunit SilA |
| 386_plasmid_AA831 | *Phytobacter diazotrophicus* | | 2 | silB | contig_2 | 57751 | 59040 | - | Cu(+)/Ag(+) efflux RND transport | plus | STRESS | METAL | COPPER/SILVER | COPPER/SILVER | BLASTX | 430 | 430 | 100 | 96,05 | 430 | AAD11748.1 | Cu(+)/Ag(+) efflux RND transporter periplasmic adaptor subunit Si |
| 386_plasmid_AA831 | *Phytobacter diazotrophicus* | | 2 | silF | contig_2 | 59157 | 59507 | - | Cu(+)/Ag(+) efflux RND transport | plus | STRESS | METAL | COPPER/SILVER | COPPER/SILVER | BLASTX | 117 | 117 | 100 | 96,58 | 117 | KGL71342.1 | Cu(+)/Ag(+) efflux RND transporter periplasmic metallochaperone |
| 386_plasmid_AA831 | *Phytobacter diazotrophicus* | | 2 | silC | contig_2 | 59540 | 60922 | - | Cu(+)/Ag(+) efflux RND transport | plus | STRESS | METAL | COPPER/SILVER | COPPER/SILVER | BLASTX | 461 | 461 | 100 | 96,75 | 461 | SPD-PT96884.1 | Cu(+)/Ag(+) efflux RND transporter outer membrane channel SilC |
| 386_plasmid_AA831 | *Phytobacter diazotrophicus* | | 2 | silR | contig_2 | 61112 | 61789 | + | copper/silver response regulator | plus | STRESS | METAL | COPPER/SILVER | COPPER/SILVER | BLASTX | 226 | 226 | 100 | 97,79 | 226 | SPD-PT96883.1 | copper/silver response regulator transcription factor SilR |
| 386_plasmid_AA831 | *Phytobacter diazotrophicus* | | 2 | silS | contig_2 | 61785 | 63254 | + | copper/silver sensor histidine kina | plus | STRESS | METAL | COPPER/SILVER | COPPER/SILVER | BLASTX | 490 | 491 | 99,8 | 98,98 | 490 | SPD-PT96882.1 | copper/silver sensor histidine kinase SilS |
| 386_plasmid_AA831 | *Phytobacter diazotrophicus* | | 2 | ncrY | contig_2 | 92760 | 93179 | - | nickel resistance OB fold protein | plus | STRESS | METAL | NICKEL | NICKEL | EXACTX | 140 | 140 | 100 | 100 | 140 | ABF61437.1 | nickel resistance OB fold protein NcrY |
| 386_plasmid_AA831 | *Phytobacter diazotrophicus* | | 2 | ncrC | contig_2 | 93344 | 94471 | - | Ni(II)/Co(II) efflux transporter perr | plus | STRESS | METAL | COPPER/NICKEL | COPPER/NICKEL | EXACTX | 376 | 376 | 100 | 100 | 376 | ADF64798.1 | Ni(II)/Co(II) efflux transporter permease subunit NcrC |
| 386_plasmid_AA831 | *Phytobacter diazotrophicus* | | 2 | ncrB | contig_2 | 94487 | 94753 | - | nickel-sensing transcriptional rep | plus | STRESS | METAL | NICKEL | NICKEL | EXACTX | 89 | 89 | 100 | 100 | 89 | ABF61435.1 | nickel-sensing transcriptional repressor NcrB |
| 386_plasmid_AA831 | *Phytobacter diazotrophicus* | | 2 | ncrA | contig_2 | 94862 | 96157 | - | Metal Resistance | plus | STRESS | METAL | NICKEL | NICKEL | EXACTX | 432 | 432 | 100 | 100 | 432 | ABF61434.1 | Metal Resistance |
| 4660_chromosome | *Phytobacter ursingii* | Pu-PT4b | | fieF | contig_1 | 181421 | 182293 | + | CDF family cation-efflux transpor | plus | STRESS | METAL | NA | NA | BLASTX | 291 | 300 | 97 | 87,97 | 291 | BAB89353.1 | CDF family cation-efflux transporter FieF |
| 4660_chromosome | *Phytobacter ursingii* | Pu-PT4b | | arsR | contig_1 | 2524149 | 2524499 | + | As(III)-sensing metalloregulatory | plus | STRESS | METAL | ARSENIC | ARSENIC | EXACTX | 117 | 117 | 100 | 100 | 117 | AAB09624.1 | As(III)-sensing metalloregulatory transcriptional repressor ArsR |
| 4660_chromosome | *Phytobacter ursingii* | Pu-PT4b | | arsD | contig_1 | 2524550 | 2524909 | + | arsenite efflux transporter metallc | plus | STRESS | METAL | ARSENIC | ARSENITE | BLASTX | 120 | 120 | 100 | 98,33 | 120 | AAB09625.1 | arsenite efflux transporter metallochaperone ArsD |
| 4660_chromosome | *Phytobacter ursingii* | Pu-PT4b | | arsA | contig_1 | 2524930 | 2526678 | + | arsenite efflux transporter ATPas | plus | STRESS | METAL | ARSENIC | ARSENITE | BLASTX | 583 | 583 | 100 | 99,14 | 583 | AAB09626.1 | arsenite efflux transporter ATPase subunit ArsA |
| 4660_chromosome | *Phytobacter ursingii* | Pu-PT4b | | arsB | contig_1 | 2526730 | 2528016 | + | arsenite efflux transporter membr | plus | STRESS | METAL | ARSENIC | ARSENITE | BLASTX | 429 | 429 | 100 | 98,37 | 429 | BAA24823.1 | arsenite efflux transporter membrane subunit ArsB |
| 4660_chromosome | *Phytobacter ursingii* | Pu-PT4b | | arsC | contig_1 | 2528032 | 2528454 | + | glutaredoxin-dependent arsenate | plus | STRESS | METAL | ARSENIC | ARSENATE | BLASTX | 141 | 141 | 100 | 99,29 | 141 | AAB09628.1 | glutaredoxin-dependent arsenate reductase |
| 4660_chromosome | *Phytobacter ursingii* | Pu-PT4b | | arsC | contig_1 | 2908658 | 2909080 | - | glutaredoxin-dependent arsenate | plus | STRESS | METAL | ARSENIC | ARSENATE | BLASTX | 141 | 141 | 100 | 99,29 | 141 | AAB09628.1 | glutaredoxin-dependent arsenate reductase |
| 4660_chromosome | *Phytobacter ursingii* | Pu-PT4b | | arsB | contig_1 | 2909096 | 2910382 | - | arsenite efflux transporter membr | plus | STRESS | METAL | ARSENIC | ARSENITE | BLASTX | 429 | 429 | 100 | 98,37 | 429 | BAA24823.1 | arsenite efflux transporter membrane subunit ArsB |
| 4660_chromosome | *Phytobacter ursingii* | Pu-PT4b | | arsA | contig_1 | 2910434 | 2912182 | - | arsenite efflux transporter ATPas | plus | STRESS | METAL | ARSENIC | ARSENITE | BLASTX | 583 | 583 | 100 | 99,14 | 583 | AAB09626.1 | arsenite efflux transporter ATPase subunit ArsA |
| 4660_chromosome | *Phytobacter ursingii* | Pu-PT4b | | arsD | contig_1 | 2912203 | 2912562 | - | arsenite efflux transporter metallc | plus | STRESS | METAL | ARSENIC | ARSENITE | BLASTX | 120 | 120 | 100 | 98,33 | 120 | AAB09625.1 | arsenite efflux transporter metallochaperone ArsD |
| 4660_chromosome | *Phytobacter ursingii* | Pu-PT4b | | arsR | contig_1 | 2912613 | 2912963 | - | As(III)-sensing metalloregulatory | plus | STRESS | METAL | ARSENIC | ARSENIC | EXACTX | 117 | 117 | 100 | 100 | 117 | AAB09624.1 | As(III)-sensing metalloregulatory transcriptional repressor ArsR |
| 4660_chromosome | *Phytobacter ursingii* | Pu-PT4b | | hsp20 | contig_1 | 4078473 | 4079039 | + | small heat shock protein sHSP20 | plus | STRESS | HEAT | NA | NA | EXACTX | 189 | 189 | 100 | 100 | 189 | CDY80020.1 | small heat shock protein sHSP20 |
| 4660_chromosome | *Phytobacter ursingii* | Pu-PT4b | | clpK | contig_1 | 4079148 | 4081934 | + | heat shock survival AAA family AT | plus | STRESS | HEAT | NA | NA | BLASTX | 929 | 949 | 97,89 | 99,25 | 929 | ASF80763.1 | heat shock survival AAA family ATPase ClpK |
| 4660_plasmid_AA831 | *Phytobacter ursingii* | Pu-PT4b | 9 | merE | contig_2 | 5339 | 5572 | - | broad-spectrum mercury transpor | plus | STRESS | METAL | MERCURY | MERCURY | BLASTX | 78 | 78 | 100 | 96,15 | 78 | AAC38236.1 | broad-spectrum mercury transporter MerE |
| 4660_plasmid_AA831 | *Phytobacter ursingii* | Pu-PT4b | 9 | merD | contig_2 | 5572 | 5934 | - | mercury resistance co-regulator M | plus | STRESS | METAL | MERCURY | MERCURY | BLASTX | 121 | 121 | 100 | 90,08 | 121 | AAC38221.1 | mercury resistance co-regulator MerD |
| 4660_plasmid_AA831 | *Phytobacter ursingii* | Pu-PT4b | 9 | merA | contig_2 | 5955 | 7637 | - | mercury(II) reductase | plus | STRESS | METAL | MERCURY | MERCURY | BLASTX | 561 | 561 | 100 | 93,23 | 561 | ACU65296.1 | mercury(II) reductase |
| 4660_plasmid_AA831 | *Phytobacter ursingii* | Pu-PT4b | 9 | merT | contig_2 | 8423 | 8767 | - | mercuric transport protein MerT | plus | STRESS | METAL | MERCURY | MERCURY | BLASTX | 115 | 116 | 99,14 | 99,13 | 115 | CAA70196.1 | mercuric transport protein MerT |
| 4660_plasmid_AA831 | *Phytobacter ursingii* | Pu-PT4b | 9 | merR | contig_2 | 8872 | 9297 | + | mercury resistance transcriptiona | plus | STRESS | METAL | MERCURY | MERCURY | BLASTX | 142 | 144 | 98,61 | 92,96 | 142 | CAA77320.1 | mercury resistance transcriptional regulator MerR |
| 4660_plasmid_AA831 | *Phytobacter ursingii* | Pu-PT4b | 9 | silS | contig_2 | 52173 | 53627 | - | copper/silver sensor histidine kina | plus | STRESS | METAL | COPPER/SILVER | COPPER/SILVER | BLASTX | 485 | 491 | 98,78 | 98,14 | 485 | SPD-PT96882.1 | copper/silver sensor histidine kinase SilS |
| 4660_plasmid_AA831 | *Phytobacter ursingii* | Pu-PT4b | 9 | silR | contig_2 | 53623 | 54300 | - | copper/silver response regulator | plus | STRESS | METAL | COPPER/SILVER | COPPER/SILVER | BLASTX | 226 | 226 | 100 | 97,79 | 226 | SPD-PT96883.1 | copper/silver response regulator transcription factor SilR |
| 4660_plasmid_AA831 | *Phytobacter ursingii* | Pu-PT4b | 9 | silC | contig_2 | 54489 | 55871 | + | Cu(+)/Ag(+) efflux RND transport | plus | STRESS | METAL | COPPER/SILVER | COPPER/SILVER | BLASTX | 461 | 461 | 100 | 96,96 | 461 | SPD-PT96884.1 | Cu(+)/Ag(+) efflux RND transporter outer membrane channel SilC |
| 4660_plasmid_AA831 | *Phytobacter ursingii* | Pu-PT4b | 9 | silF | contig_2 | 55904 | 56254 | + | Cu(+)/Ag(+) efflux RND transport | plus | STRESS | METAL | COPPER/SILVER | COPPER/SILVER | BLASTX | 117 | 117 | 100 | 96,58 | 117 | KGL71342.1 | Cu(+)/Ag(+) efflux RND transporter periplasmic metallochaperone |
| 4660_plasmid_AA831 | *Phytobacter ursingii* | Pu-PT4b | 9 | silB | contig_2 | 56371 | 57660 | + | Cu(+)/Ag(+) efflux RND transport | plus | STRESS | METAL | COPPER/SILVER | COPPER/SILVER | BLASTX | 430 | 430 | 100 | 96,05 | 430 | AAD11748.1 | Cu(+)/Ag(+) efflux RND transporter periplasmic adaptor subunit Si |
| 4660_plasmid_AA831 | *Phytobacter ursingii* | Pu-PT4b | 9 | silA | contig_2 | 57674 | 60817 | + | Cu(+)/Ag(+) efflux RND transport | plus | STRESS | METAL | COPPER/SILVER | COPPER/SILVER | BLASTX | 1048 | 1048 | 100 | 99,14 | 1048 | AAD11749.1 | Cu(+)/Ag(+) efflux RND transporter permease subunit SilA |
| 4660_plasmid_AA831 | *Phytobacter ursingii* | Pu-PT4b | 9 | silP | contig_2 | 61445 | 63913 | + | Ag(+)-translocating P-type ATPas | plus | STRESS | METAL | SILVER | SILVER | BLASTX | 823 | 824 | 100 | 98,54 | 824 | AAD11750.1 | Ag(+)-translocating P-type ATPase SilP |
| 4660_plasmid_AA831 | *Phytobacter ursingii* | Pu-PT4b | 9 | pcoA | contig_2 | 65898 | 67712 | + | multicopper oxidase PcoA | plus | STRESS | METAL | COPPER | COPPER | EXACTX | 605 | 605 | 100 | 100 | 605 | CAA58525.1 | multicopper oxidase PcoA |
| 4660_plasmid_AA831 | *Phytobacter ursingii* | Pu-PT4b | 9 | pcoB | contig_2 | 67721 | 68608 | + | copper-binding protein PcoB | plus | STRESS | METAL | COPPER | COPPER | BLASTX | 296 | 296 | 100 | 99,66 | 296 | CAA58526.1 | copper-binding protein PcoB |
| 4660_plasmid_AA831 | *Phytobacter ursingii* | Pu-PT4b | 9 | pcoC | contig_2 | 68651 | 69028 | + | copper resistance system metallc | plus | STRESS | METAL | COPPER | COPPER | EXACTX | 126 | 126 | 100 | 100 | 126 | CAA58527.1 | copper resistance system metallochaperone PcoC |
| 4660_plasmid_AA831 | *Phytobacter ursingii* | Pu-PT4b | 9 | pcoD | contig_2 | 69036 | 69962 | + | copper resistance inner membrar | plus | STRESS | METAL | COPPER | COPPER | EXACTX | 309 | 309 | 100 | 100 | 309 | CAA58528.1 | copper resistance inner membrane protein PcoD |
| 4660_plasmid_AA831 | *Phytobacter ursingii* | Pu-PT4b | 9 | pcoR | contig_2 | 70020 | 70697 | + | copper response regulator transc | plus | STRESS | METAL | COPPER | COPPER | EXACTX | 226 | 226 | 100 | 100 | 226 | CAA58529.1 | copper response regulator transcription factor PcoR |
| 4660_plasmid_AA831 | *Phytobacter ursingii* | Pu-PT4b | 9 | pcoS | contig_2 | 70697 | 72094 | + | copper resistance membrane spa | plus | STRESS | METAL | COPPER | COPPER | BLASTX | 466 | 466 | 100 | 98,71 | 466 | CAA58530.1 | copper resistance membrane spanning protein PcoS |
| 4660_plasmid_AA831 | *Phytobacter ursingii* | Pu-PT4b | 9 | arsC | contig_2 | 104171 | 104593 | - | glutaredoxin-dependent arsenate | plus | STRESS | METAL | ARSENIC | ARSENATE | BLASTX | 141 | 141 | 100 | 99,29 | 141 | AAB09628.1 | glutaredoxin-dependent arsenate reductase |
| 4660_plasmid_AA831 | *Phytobacter ursingii* | Pu-PT4b | 9 | arsB | contig_2 | 104609 | 105895 | - | arsenite efflux transporter membr | plus | STRESS | METAL | ARSENIC | ARSENITE | BLASTX | 429 | 429 | 100 | 98,37 | 429 | BAA24823.1 | arsenite efflux transporter membrane subunit ArsB |
| 4660_plasmid_AA831 | *Phytobacter ursingii* | Pu-PT4b | 9 | arsA | contig_2 | 105947 | 107695 | - | arsenite efflux transporter ATPas | plus | STRESS | METAL | ARSENIC | ARSENITE | BLASTX | 583 | 583 | 100 | 99,14 | 583 | AAB09626.1 | arsenite efflux transporter ATPase subunit ArsA |
| 4660_plasmid_AA831 | *Phytobacter ursingii* | Pu-PT4b | 9 | arsD | contig_2 | 107716 | 108075 | - | arsenite efflux transporter metallc | plus | STRESS | METAL | ARSENIC | ARSENITE | BLASTX | 120 | 120 | 100 | 98,33 | 120 | AAB09625.1 | arsenite efflux transporter metallochaperone ArsD |
| 4660_plasmid_AA831 | *Phytobacter ursingii* | Pu-PT4b | 9 | arsR | contig_2 | 108126 | 108476 | - | As(III)-sensing metalloregulatory | plus | STRESS | METAL | ARSENIC | ARSENIC | EXACTX | 117 | 117 | 100 | 100 | 117 | AAB09624.1 | As(III)-sensing metalloregulatory transcriptional repressor ArsR |
| 487_chromosome | *Phytobacter diazotrophicus* | PD-PT1 | | silS | contig_1 | 2054515 | 2055984 | - | copper/silver sensor histidine kina | plus | STRESS | METAL | COPPER/SILVER | COPPER/SILVER | BLASTX | 490 | 491 | 99,8 | 98,78 | 490 | SPD-PT96882.1 | copper/silver sensor histidine kinase SilS |
| 487_chromosome | *Phytobacter diazotrophicus* | PD-PT1 | | silR | contig_1 | 2055980 | 2056657 | - | copper/silver response regulator | plus | STRESS | METAL | COPPER/SILVER | COPPER/SILVER | BLASTX | 226 | 226 | 100 | 97,79 | 226 | SPD-PT96883.1 | copper/silver response regulator transcription factor SilR |
| 487_chromosome | *Phytobacter diazotrophicus* | PD-PT1 | | silC | contig_1 | 2056847 | 2058229 | + | Cu(+)/Ag(+) efflux RND transport | plus | STRESS | METAL | COPPER/SILVER | COPPER/SILVER | BLASTX | 461 | 461 | 100 | 96,96 | 461 | SPD-PT96884.1 | Cu(+)/Ag(+) efflux RND transporter outer membrane channel SilC |
| 487_chromosome | *Phytobacter diazotrophicus* | PD-PT1 | | silF | contig_1 | 2058262 | 2058612 | + | Cu(+)/Ag(+) efflux RND transport | plus | STRESS | METAL | COPPER/SILVER | COPPER/SILVER | BLASTX | 117 | 117 | 100 | 96,58 | 117 | KGL71342.1 | Cu(+)/Ag(+) efflux RND transporter periplasmic metallochaperone |
| 487_chromosome | *Phytobacter diazotrophicus* | PD-PT1 | | silB | contig_1 | 2058729 | 2060018 | + | Cu(+)/Ag(+) efflux RND transport | plus | STRESS | METAL | COPPER/SILVER | COPPER/SILVER | BLASTX | 430 | 430 | 100 | 96,28 | 430 | AAD11748.1 | Cu(+)/Ag(+) efflux RND transporter periplasmic adaptor subunit Si |
| 487_chromosome | *Phytobacter diazotrophicus* | PD-PT1 | | silA | contig_1 | 2060032 | 2063175 | + | Cu(+)/Ag(+) efflux RND transport | plus | STRESS | METAL | COPPER/SILVER | COPPER/SILVER | BLASTX | 1048 | 1048 | 100 | 99,33 | 1048 | AAD11749.1 | Cu(+)/Ag(+) efflux RND transporter permease subunit SilA |
| 487_chromosome | *Phytobacter diazotrophicus* | PD-PT1 | | silP | contig_1 | 2063803 | 2066271 | + | Ag(+)-translocating P-type ATPas | plus | STRESS | METAL | SILVER | SILVER | BLASTX | 823 | 824 | 100 | 98,3 | 824 | AAD11750.1 | Ag(+)-translocating P-type ATPase SilP |
| 487_chromosome | *Phytobacter diazotrophicus* | PD-PT1 | | pcoA | contig_1 | 2068256 | 2070070 | + | multicopper oxidase PcoA | plus | STRESS | METAL | COPPER | COPPER | EXACTX | 605 | 605 | 100 | 100 | 605 | CAA58525.1 | multicopper oxidase PcoA |
| 487_chromosome | *Phytobacter diazotrophicus* | PD-PT1 | | pcoB | contig_1 | 2070079 | 2070966 | + | copper-binding protein PcoB | plus | STRESS | METAL | COPPER | COPPER | EXACTX | 296 | 296 | 100 | 100 | 296 | CAA58526.1 | copper-binding protein PcoB |
| 487_chromosome | *Phytobacter diazotrophicus* | PD-PT1 | | pcoC | contig_1 | 2071009 | 2071386 | + | copper resistance system metallc | plus | STRESS | METAL | COPPER | COPPER | EXACTX | 126 | 126 | 100 | 100 | 126 | CAA58527.1 | copper resistance system metallochaperone PcoC |
| 487_chromosome | *Phytobacter diazotrophicus* | PD-PT1 | | pcoD | contig_1 | 2071394 | 2072320 | + | copper resistance inner membrar | plus | STRESS | METAL | COPPER | COPPER | BLASTX | 309 | 309 | 100 | 99,68 | 309 | CAA58528.1 | copper resistance inner membrane protein PcoD |
| 487_chromosome | *Phytobacter diazotrophicus* | PD-PT1 | | pcoR | contig_1 | 2072378 | 2073055 | + | copper response regulator transc | plus | STRESS | METAL | COPPER | COPPER | BLASTX | 226 | 226 | 100 | 99,56 | 226 | CAA58529.1 | copper response regulator transcription factor PcoR |
| 487_chromosome | *Phytobacter diazotrophicus* | PD-PT1 | | pcoS | contig_1 | 2073055 | 2074452 | + | copper resistance membrane spa | plus | STRESS | METAL | COPPER | COPPER | BLASTX | 466 | 466 | 100 | 98,71 | 466 | CAA58530.1 | copper resistance membrane spanning protein PcoS |
| 487_chromosome | *Phytobacter diazotrophicus* | PD-PT1 | | arsC | contig_1 | 2513908 | 2514330 | + | glutaredoxin-dependent arsenate | plus | STRESS | METAL | ARSENIC | ARSENATE | BLASTX | 141 | 141 | 100 | 92,2 | 141 | BAA24824.1 | glutaredoxin-dependent arsenate reductase |
| 487_chromosome | *Phytobacter diazotrophicus* | PD-PT1 | | oqxA | contig_1 | 3246334 | 3247506 | + | multidrug efflux RND transporter | core | AMR | AMR | PHENICOL/QUINOLO | PHENICOL/QUINOL | BLASTX | 391 | 391 | 100 | 90,54 | 391 | WP_002914189. | multidrug efflux RND transporter periplasmic adaptor subunit Oqx |
| 487_chromosome | *Phytobacter diazotrophicus* | PD-PT1 | | oqxB | contig_1 | 3247533 | 3250682 | + | multidrug efflux RND transporter | core | AMR | AMR | PHENICOL/QUINOLO | PHENICOL/QUINOL | BLASTX | 1050 | 1050 | 100 | 97,05 | 1050 | WP_004174783. | multidrug efflux RND transporter permease subunit OqxB5 |
| 487_chromosome | *Phytobacter diazotrophicus* | PD-PT1 | | fieF | contig_1 | 5617273 | 5618148 | - | CDF family cation-efflux transpor | plus | STRESS | METAL | NA | NA | BLASTX | 292 | 300 | 97,33 | 88,36 | 292 | BAE77395.1 | CDF family cation-efflux transporter FieF |
| 487_plasmid_1 | *Phytobacter diazotrophicus* | PD-PT1 | 1 | blaTEM-1 | contig_2 | 17602 | 18459 | + | broad-spectrum class A beta-lacta | core | AMR | AMR | BETA-LACTAM | BETA-LACTAM | ALLELEX | 286 | 286 | 100 | 100 | 286 | WP_000027057. | broad-spectrum class A beta-lactamase TEM-1 |
| 487_plasmid_1 | *Phytobacter diazotrophicus* | PD-PT1 | 1 | merR | contig_2 | 25058 | 25483 | - | mercury resistance transcriptiona | plus | STRESS | METAL | MERCURY | MERCURY | BLASTX | 142 | 144 | 98,61 | 92,96 | 142 | CAA77320.1 | mercury resistance transcriptional regulator MerR |
| 487_plasmid_1 | *Phytobacter diazotrophicus* | PD-PT1 | 1 | merT | contig_2 | 25573 | 25917 | + | mercuric transport protein MerT | plus | STRESS | METAL | MERCURY | MERCURY | BLASTX | 115 | 116 | 99,14 | 99,13 | 115 | CAA70196.1 | mercuric transport protein MerT |
| 487_plasmid_1 | *Phytobacter diazotrophicus* | PD-PT1 | 1 | merA | contig_2 | 26703 | 28385 | + | mercury(II) reductase | plus | STRESS | METAL | MERCURY | MERCURY | BLASTX | 561 | 561 | 100 | 93,05 | 561 | ACU65296.1 | mercury(II) reductase |
| 487_plasmid_1 | *Phytobacter diazotrophicus* | PD-PT1 | 1 | merD | contig_2 | 28406 | 28768 | + | mercury resistance co-regulator M | plus | STRESS | METAL | MERCURY | MERCURY | BLASTX | 121 | 121 | 100 | 90,08 | 121 | AAC38221.1 | mercury resistance co-regulator MerD |
| 487_plasmid_1 | *Phytobacter diazotrophicus* | PD-PT1 | 1 | merE | contig_2 | 28768 | 29001 | + | broad-spectrum mercury transpor | plus | STRESS | METAL | MERCURY | MERCURY | BLASTX | 78 | 78 | 100 | 96,15 | 78 | AAC38236.1 | broad-spectrum mercury transporter MerE |
| 487_plasmid_1 | *Phytobacter diazotrophicus* | PD-PT1 | 1 | aac(6')-IIc | contig_2 | 41392 | 41970 | + | aminoglycoside N-acetyltransfera | core | AMR | AMR | AMINOGLYCOSIDE | GENTAMICIN/KANA | EXACTX | 193 | 193 | 100 | 100 | 193 | WP_012695484. | aminoglycoside N-acetyltransferase AAC(6')-IIc |
| 487_plasmid_1 | *Phytobacter diazotrophicus* | PD-PT1 | 1 | aac(3)-IIg | contig_2 | 44058 | 44864 | + | aminoglycoside N-acetyltransfera | core | AMR | AMR | AMINOGLYCOSIDE | GENTAMICIN | EXACTX | 269 | 269 | 100 | 100 | 269 | WP_012695485. | aminoglycoside N-acetyltransferase AAC(3)-IIg |
| 487_plasmid_1 | *Phytobacter diazotrophicus* | PD-PT1 | 1 | arr | contig_2 | 44995 | 45405 | + | NAD(+)--rifampin ADP-ribosyltrar | core | AMR | AMR | RIFAMYCIN | RIFAMYCIN | EXACTX | 137 | 137 | 100 | 100 | 137 | WP_012695486. | NAD(+)--rifampin ADP-ribosyltransferase |
| 487_plasmid_1 | *Phytobacter diazotrophicus* | PD-PT1 | 1 | ere(A) | contig_2 | 46289 | 47326 | + | EreA family erythromycin esteras | core | AMR | AMR | MACROLIDE | ERYTHROMYCIN | PARTIALX | 346 | 408 | 84,8 | 100 | 346 | WP_021566672. | EreA family erythromycin esterase |
| 487_plasmid_1 | *Phytobacter diazotrophicus* | PD-PT1 | 1 | qacEdelta1 | contig_2 | 47512 | 47856 | + | quaternary ammonium compounc | core | STRESS | BIOCIDE | QUATERNARY AMM | QUATERNARY AMM | ALLELEX | 115 | 115 | 100 | 100 | 115 | WP_000679427. | quaternary ammonium compound efflux SMR transporter QacE de |
| 487_plasmid_1 | *Phytobacter diazotrophicus* | PD-PT1 | 1 | sul1 | contig_2 | 47853 | 48689 | + | sulfonamide-resistant dihydropter | core | AMR | AMR | SULFONAMIDE | SULFONAMIDE | EXACTX | 279 | 279 | 100 | 100 | 279 | WP_000259031. | sulfonamide-resistant dihydropteroate synthase Sul1 |
| 487_plasmid_1 | *Phytobacter diazotrophicus* | PD-PT1 | 1 | qnrB4 | contig_2 | 57413 | 58054 | - | quinolone resistance pentapeptid | core | AMR | AMR | QUINOLONE | QUINOLONE | ALLELEX | 214 | 214 | 100 | 100 | 214 | WP_017900990. | quinolone resistance pentapeptide repeat protein QnrB4 |
| 487_plasmid_1 | *Phytobacter diazotrophicus* | PD-PT1 | 1 | blaDHA-7 | contig_2 | 62181 | 63317 | - | extended-spectrum class C beta- | core | AMR | AMR | BETA-LACTAM | CEPHALOSPORIN | ALLELEX | 379 | 379 | 100 | 100 | 379 | WP_058648119. | extended-spectrum class C beta-lactamase DHA-7 |
| 487_plasmid_1 | *Phytobacter diazotrophicus* | PD-PT1 | 1 | qacE | contig_2 | 64613 | 64897 | + | quaternary ammonium compounc | core | STRESS | BIOCIDE | QUATERNARY AMM | QUATERNARY AMM | PARTIALX | 95 | 115 | 82,61 | 95,79 | 95 | WP_000679427. | quaternary ammonium compound efflux SMR transporter QacE de |
| 487_plasmid_1 | *Phytobacter diazotrophicus* | PD-PT1 | 1 | sul1 | contig_2 | 64894 | 65730 | + | sulfonamide-resistant dihydropter | core | AMR | AMR | SULFONAMIDE | SULFONAMIDE | EXACTX | 279 | 279 | 100 | 100 | 279 | WP_000259031. | sulfonamide-resistant dihydropteroate synthase Sul1 |
| 487_plasmid_1 | *Phytobacter diazotrophicus* | PD-PT1 | 1 | blaSHV-12 | contig_2 | 70724 | 71581 | - | extended-spectrum class A beta-l | core | AMR | AMR | BETA-LACTAM | CEFIDEROCOL/CEF | ALLELEX | 286 | 286 | 100 | 100 | 286 | WP_002904004. | extended-spectrum class A beta-lactamase SHV-12 |
| 5218_chromosome | *Phytobacter ursingii* | Pu-PT4 | | fieF | contig_1 | 609755 | 610627 | + | CDF family cation-efflux transpor | plus | STRESS | METAL | NA | NA | BLASTX | 291 | 300 | 97 | 87,97 | 291 | BAB89353.1 | CDF family cation-efflux transporter FieF |

| | | | | | | | | | | | | | | | | | | | | | | |
|---|---|---|---|---|---|---|---|---|---|---|---|---|---|---|---|---|---|---|---|---|---|---|
| 5218_chromosome | *Phytobacter ursingii* | Pu-PT4 | | aph(3')-Ia | contig_1 | 1894907 | 1895719 | + | aminoglycoside O-phosphotransf | core | AMR | AMR | AMINOGLYCOSIDE | KANAMYCIN | EXACTX | 271 | 271 | 100 | 100 | 271 | WP_012695470. | aminoglycoside O-phosphotransferase APH(3')-Ia |
| 5218_chromosome | *Phytobacter ursingii* | Pu-PT4 | | clpK | contig_1 | 1903439 | 1906225 | - | heat shock survival AAA family AT | plus | STRESS | HEAT | NA | NA | BLASTX | 929 | 949 | 97,89 | 99,25 | 929 | ASF80763.1 | heat shock survival AAA family ATPase ClpK |
| 5218_chromosome | *Phytobacter ursingii* | Pu-PT4 | | hsp20 | contig_1 | 1906334 | 1906900 | - | small heat shock protein sHSP20 | plus | STRESS | HEAT | NA | NA | EXACTX | 189 | 189 | 100 | 100 | 189 | CDY80020.1 | small heat shock protein sHSP20 |
| 5218_chromosome | *Phytobacter ursingii* | Pu-PT4 | | arsR | contig_1 | 3072315 | 3072665 | + | As(III)-sensing metalloregulatory | plus | STRESS | METAL | ARSENIC | ARSENIC | EXACTX | 117 | 117 | 100 | 100 | 117 | AAB09624.1 | As(III)-sensing metalloregulatory transcriptional repressor ArsR |
| 5218_chromosome | *Phytobacter ursingii* | Pu-PT4 | | arsD | contig_1 | 3072716 | 3073075 | + | arsenite efflux transporter metallc | plus | STRESS | METAL | ARSENIC | ARSENITE | BLASTX | 120 | 120 | 100 | 98,33 | 120 | AAB09625.1 | arsenite efflux transporter metallochaperone ArsD |
| 5218_chromosome | *Phytobacter ursingii* | Pu-PT4 | | arsA | contig_1 | 3073096 | 3074844 | + | arsenite efflux transporter ATPase | plus | STRESS | METAL | ARSENIC | ARSENITE | BLASTX | 583 | 583 | 100 | 99,14 | 583 | AAB09626.1 | arsenite efflux transporter ATPase subunit ArsA |
| 5218_chromosome | *Phytobacter ursingii* | Pu-PT4 | | arsB | contig_1 | 3074896 | 3076182 | + | arsenite efflux transporter membr | plus | STRESS | METAL | ARSENIC | ARSENITE | BLASTX | 429 | 429 | 100 | 98,37 | 429 | BAA24823.1 | arsenite efflux transporter membrane subunit ArsB |
| 5218_chromosome | *Phytobacter ursingii* | Pu-PT4 | | arsC | contig_1 | 3076198 | 3076620 | + | glutaredoxin-dependent arsenate | plus | STRESS | METAL | ARSENIC | ARSENATE | BLASTX | 141 | 141 | 100 | 99,29 | 141 | AAB09628.1 | glutaredoxin-dependent arsenate reductase |
| 5218_chromosome | *Phytobacter ursingii* | Pu-PT4 | | aph(3')-Ia | contig_1 | 3378864 | 3379676 | - | aminoglycoside O-phosphotransf | core | AMR | AMR | AMINOGLYCOSIDE | KANAMYCIN | EXACTX | 271 | 271 | 100 | 100 | 271 | WP_012695470. | aminoglycoside O-phosphotransferase APH(3')-Ia |
| 5218_chromosome | *Phytobacter ursingii* | Pu-PT4 | | aph(3')-Ia | contig_1 | 3387625 | 3388437 | - | aminoglycoside O-phosphotransf | core | AMR | AMR | AMINOGLYCOSIDE | KANAMYCIN | EXACTX | 271 | 271 | 100 | 100 | 271 | WP_012695470. | aminoglycoside O-phosphotransferase APH(3')-Ia |
| 5218_chromosome | *Phytobacter ursingii* | Pu-PT4 | | arsC | contig_1 | 3480878 | 3481300 | - | glutaredoxin-dependent arsenate | plus | STRESS | METAL | ARSENIC | ARSENATE | BLASTX | 141 | 141 | 100 | 99,29 | 141 | AAB09628.1 | glutaredoxin-dependent arsenate reductase |
| 5218_chromosome | *Phytobacter ursingii* | Pu-PT4 | | arsB | contig_1 | 3481316 | 3482602 | - | arsenite efflux transporter membr | plus | STRESS | METAL | ARSENIC | ARSENITE | BLASTX | 429 | 429 | 100 | 98,37 | 429 | BAA24823.1 | arsenite efflux transporter membrane subunit ArsB |
| 5218_chromosome | *Phytobacter ursingii* | Pu-PT4 | | arsA | contig_1 | 3482654 | 3484402 | - | arsenite efflux transporter ATPase | plus | STRESS | METAL | ARSENIC | ARSENITE | BLASTX | 583 | 583 | 100 | 99,14 | 583 | AAB09626.1 | arsenite efflux transporter ATPase subunit ArsA |
| 5218_chromosome | *Phytobacter ursingii* | Pu-PT4 | | arsD | contig_1 | 3484423 | 3484782 | - | arsenite efflux transporter metallc | plus | STRESS | METAL | ARSENIC | ARSENITE | BLASTX | 120 | 120 | 100 | 98,33 | 120 | AAB09625.1 | arsenite efflux transporter metallochaperone ArsD |
| 5218_chromosome | *Phytobacter ursingii* | Pu-PT4 | | arsR | contig_1 | 3484833 | 3485183 | - | As(III)-sensing metalloregulatory | plus | STRESS | METAL | ARSENIC | ARSENIC | EXACTX | 117 | 117 | 100 | 100 | 117 | AAB09624.1 | As(III)-sensing metalloregulatory transcriptional repressor ArsR |
| 5218_chromosome | *Phytobacter ursingii* | Pu-PT4 | | aph(3')-Ia | contig_1 | 3982621 | 3983433 | + | aminoglycoside O-phosphotransf | core | AMR | AMR | AMINOGLYCOSIDE | KANAMYCIN | EXACTX | 271 | 271 | 100 | 100 | 271 | WP_012695470. | aminoglycoside O-phosphotransferase APH(3')-Ia |
| 5218_plasmid | *Phytobacter ursingii* | Pu-PT4 | 4 | silS | contig_2 | 45786 | 47240 | - | copper/silver sensor histidine kina | plus | STRESS | METAL | COPPER/SILVER | COPPER/SILVER | BLASTX | 485 | 491 | 98,78 | 98,14 | 485 | SPD-PT96882.1 | copper/silver sensor histidine kinase SilS |
| 5218_plasmid | *Phytobacter ursingii* | Pu-PT4 | 4 | silR | contig_2 | 47236 | 47913 | - | copper/silver response regulator | plus | STRESS | METAL | COPPER/SILVER | COPPER/SILVER | BLASTX | 226 | 226 | 100 | 97,79 | 226 | SPD-PT96883.1 | copper/silver response regulator transcription factor SilR |
| 5218_plasmid | *Phytobacter ursingii* | Pu-PT4 | 4 | silC | contig_2 | 48102 | 49484 | + | Cu(+)/Ag(+) efflux RND transport | plus | STRESS | METAL | COPPER/SILVER | COPPER/SILVER | BLASTX | 461 | 461 | 100 | 96,96 | 461 | SPD-PT96884.1 | Cu(+)/Ag(+) efflux RND transporter outer membrane channel SilC |
| 5218_plasmid | *Phytobacter ursingii* | Pu-PT4 | 4 | silF | contig_2 | 49517 | 49867 | + | Cu(+)/Ag(+) efflux RND transport | plus | STRESS | METAL | COPPER/SILVER | COPPER/SILVER | BLASTX | 117 | 117 | 100 | 96,58 | 117 | KGL71342.1 | Cu(+)/Ag(+) efflux RND transporter periplasmic metallochaperone |
| 5218_plasmid | *Phytobacter ursingii* | Pu-PT4 | 4 | silB | contig_2 | 49984 | 51273 | + | Cu(+)/Ag(+) efflux RND transport | plus | STRESS | METAL | COPPER/SILVER | COPPER/SILVER | BLASTX | 430 | 430 | 100 | 96,05 | 430 | AAD11748.1 | Cu(+)/Ag(+) efflux RND transporter periplasmic adaptor subunit Si |
| 5218_plasmid | *Phytobacter ursingii* | Pu-PT4 | 4 | silA | contig_2 | 51287 | 54430 | + | Cu(+)/Ag(+) efflux RND transport | plus | STRESS | METAL | COPPER/SILVER | COPPER/SILVER | BLASTX | 1048 | 1048 | 100 | 99,14 | 1048 | AAD11749.1 | Cu(+)/Ag(+) efflux RND transporter permease subunit SilA |
| 5218_plasmid | *Phytobacter ursingii* | Pu-PT4 | 4 | silP | contig_2 | 55058 | 57526 | + | Ag(+)-translocating P-type ATPas | plus | STRESS | METAL | SILVER | SILVER | BLASTX | 823 | 824 | 100 | 98,54 | 824 | AAD11750.1 | Ag(+)-translocating P-type ATPase SilP |
| 5218_plasmid | *Phytobacter ursingii* | Pu-PT4 | 4 | pcoA | contig_2 | 59511 | 61325 | + | multicopper oxidase PcoA | plus | STRESS | METAL | COPPER | COPPER | EXACTX | 605 | 605 | 100 | 100 | 605 | CAA58525.1 | multicopper oxidase PcoA |
| 5218_plasmid | *Phytobacter ursingii* | Pu-PT4 | 4 | pcoB | contig_2 | 61334 | 62221 | + | copper-binding protein PcoB | plus | STRESS | METAL | COPPER | COPPER | BLASTX | 296 | 296 | 100 | 99,66 | 296 | CAA58526.1 | copper-binding protein PcoB |
| 5218_plasmid | *Phytobacter ursingii* | Pu-PT4 | 4 | pcoC | contig_2 | 62264 | 62641 | + | copper resistance system metallc | plus | STRESS | METAL | COPPER | COPPER | EXACTX | 126 | 126 | 100 | 100 | 126 | CAA58527.1 | copper resistance system metallochaperone PcoC |
| 5218_plasmid | *Phytobacter ursingii* | Pu-PT4 | 4 | pcoD | contig_2 | 62649 | 63575 | + | copper resistance inner membrar | plus | STRESS | METAL | COPPER | COPPER | EXACTX | 309 | 309 | 100 | 100 | 309 | CAA58528.1 | copper resistance inner membrane protein PcoD |
| 5218_plasmid | *Phytobacter ursingii* | Pu-PT4 | 4 | pcoR | contig_2 | 63633 | 64310 | + | copper response regulator transc | plus | STRESS | METAL | COPPER | COPPER | EXACTX | 226 | 226 | 100 | 100 | 226 | CAA58529.1 | copper response regulator transcription factor PcoR |
| 5218_plasmid | *Phytobacter ursingii* | Pu-PT4 | 4 | pcoS | contig_2 | 64310 | 65707 | + | copper resistance membrane spa | plus | STRESS | METAL | COPPER | COPPER | BLASTX | 466 | 466 | 100 | 98,71 | 466 | CAA58530.1 | copper resistance membrane spanning protein PcoS |
| 5218_plasmid | *Phytobacter ursingii* | Pu-PT4 | 4 | aph(3')-Ia | contig_2 | 70319 | 71131 | + | aminoglycoside O-phosphotransf | core | AMR | AMR | AMINOGLYCOSIDE | KANAMYCIN | EXACTX | 271 | 271 | 100 | 100 | 271 | WP_012695470. | aminoglycoside O-phosphotransferase APH(3')-Ia |
| 5218_plasmid | *Phytobacter ursingii* | Pu-PT4 | 4 | merE | contig_2 | 115661 | 115894 | - | broad-spectrum mercury transpor | plus | STRESS | METAL | MERCURY | MERCURY | BLASTX | 78 | 78 | 100 | 96,15 | 78 | AAC38236.1 | broad-spectrum mercury transporter MerE |
| 5218_plasmid | *Phytobacter ursingii* | Pu-PT4 | 4 | merD | contig_2 | 115894 | 116256 | - | mercury resistance co-regulator M | plus | STRESS | METAL | MERCURY | MERCURY | BLASTX | 121 | 121 | 100 | 90,08 | 121 | AAC38221.1 | mercury resistance co-regulator MerD |
| 5218_plasmid | *Phytobacter ursingii* | Pu-PT4 | 4 | merA | contig_2 | 116277 | 117959 | - | mercury(II) reductase | plus | STRESS | METAL | MERCURY | MERCURY | BLASTX | 561 | 561 | 100 | 93,23 | 561 | ACU65296.1 | mercury(II) reductase |
| 5218_plasmid | *Phytobacter ursingii* | Pu-PT4 | 4 | merT | contig_2 | 118745 | 119089 | - | mercuric transport protein MerT | plus | STRESS | METAL | MERCURY | MERCURY | BLASTX | 115 | 116 | 99,14 | 99,13 | 115 | CAA70196.1 | mercuric transport protein MerT |
| 5218_plasmid | *Phytobacter ursingii* | Pu-PT4 | 4 | merR | contig_2 | 119179 | 119604 | + | mercury resistance transcriptiona | plus | STRESS | METAL | MERCURY | MERCURY | BLASTX | 142 | 144 | 98,61 | 92,96 | 142 | CAA77320.1 | mercury resistance transcriptional regulator MerR |
| 5218_plasmid | *Phytobacter ursingii* | Pu-PT4 | 4 | sul1 | contig_2 | 131981 | 132817 | - | sulfonamide-resistant dihydropter | core | AMR | AMR | SULFONAMIDE | SULFONAMIDE | EXACTX | 279 | 279 | 100 | 100 | 279 | WP_000259031. | sulfonamide-resistant dihydropteroate synthase Sul1 |
| 5218_plasmid | *Phytobacter ursingii* | Pu-PT4 | 4 | qacEdelta1 | contig_2 | 132814 | 133158 | - | quaternary ammonium compound | core | STRESS | BIOCIDE | QUATERNARY AMM | QUATERNARY AMM | ALLELEX | 115 | 115 | 100 | 100 | 115 | WP_000679427. | quaternary ammonium compound efflux SMR transporter QacE de |
| 5218_plasmid | *Phytobacter ursingii* | Pu-PT4 | 4 | aadA2 | contig_2 | 133325 | 134113 | - | ANT(3'')-Ia family aminoglycoside | core | AMR | AMR | AMINOGLYCOSIDE | STREPTOMYCIN | EXACTX | 263 | 263 | 100 | 100 | 263 | WP_001261740. | ANT(3'')-Ia family aminoglycoside nucleotidyltransferase AadA2 |
| 5218_plasmid | *Phytobacter ursingii* | Pu-PT4 | 4 | ant(2'')-Ia | contig_2 | 134174 | 134704 | - | aminoglycoside nucleotidyltransfe | core | AMR | AMR | AMINOGLYCOSIDE | GENTAMICIN/KANA | EXACTX | 177 | 177 | 100 | 100 | 177 | WP_000381802. | aminoglycoside nucleotidyltransferase ANT(2'')-Ia |
| 5218_plasmid | *Phytobacter ursingii* | Pu-PT4 | 4 | arsR | contig_2 | 182756 | 183106 | + | As(III)-sensing metalloregulatory | plus | STRESS | METAL | ARSENIC | ARSENIC | EXACTX | 117 | 117 | 100 | 100 | 117 | AAB09624.1 | As(III)-sensing metalloregulatory transcriptional repressor ArsR |
| 5218_plasmid | *Phytobacter ursingii* | Pu-PT4 | 4 | arsD | contig_2 | 183157 | 183516 | + | arsenite efflux transporter metallc | plus | STRESS | METAL | ARSENIC | ARSENITE | BLASTX | 120 | 120 | 100 | 98,33 | 120 | AAB09625.1 | arsenite efflux transporter metallochaperone ArsD |
| 5218_plasmid | *Phytobacter ursingii* | Pu-PT4 | 4 | arsA | contig_2 | 183537 | 185285 | + | arsenite efflux transporter ATPase | plus | STRESS | METAL | ARSENIC | ARSENITE | BLASTX | 583 | 583 | 100 | 99,14 | 583 | AAB09626.1 | arsenite efflux transporter ATPase subunit ArsA |
| 5218_plasmid | *Phytobacter ursingii* | Pu-PT4 | 4 | arsB | contig_2 | 185337 | 186623 | + | arsenite efflux transporter membr | plus | STRESS | METAL | ARSENIC | ARSENITE | BLASTX | 429 | 429 | 100 | 98,37 | 429 | BAA24823.1 | arsenite efflux transporter membrane subunit ArsB |
| 5218_plasmid | *Phytobacter ursingii* | Pu-PT4 | 4 | arsC | contig_2 | 186639 | 187061 | + | glutaredoxin-dependent arsenate | plus | STRESS | METAL | ARSENIC | ARSENATE | BLASTX | 141 | 141 | 100 | 99,29 | 141 | AAB09628.1 | glutaredoxin-dependent arsenate reductase |
| 522_chromosome | *Phytobacter diazotrophicus* | PD-PT1 | | silS | contig_1 | 2063431 | 2064900 | - | copper/silver sensor histidine kina | plus | STRESS | METAL | COPPER/SILVER | COPPER/SILVER | BLASTX | 490 | 491 | 99,8 | 98,78 | 490 | SPD-PT96882.1 | copper/silver sensor histidine kinase SilS |
| 522_chromosome | *Phytobacter diazotrophicus* | PD-PT1 | | silR | contig_1 | 2064896 | 2065573 | - | copper/silver response regulator | plus | STRESS | METAL | COPPER/SILVER | COPPER/SILVER | BLASTX | 226 | 226 | 100 | 97,79 | 226 | SPD-PT96883.1 | copper/silver response regulator transcription factor SilR |
| 522_chromosome | *Phytobacter diazotrophicus* | PD-PT1 | | silC | contig_1 | 2065763 | 2067145 | + | Cu(+)/Ag(+) efflux RND transport | plus | STRESS | METAL | COPPER/SILVER | COPPER/SILVER | BLASTX | 461 | 461 | 100 | 96,96 | 461 | SPD-PT96884.1 | Cu(+)/Ag(+) efflux RND transporter outer membrane channel SilC |
| 522_chromosome | *Phytobacter diazotrophicus* | PD-PT1 | | silF | contig_1 | 2067178 | 2067528 | + | Cu(+)/Ag(+) efflux RND transport | plus | STRESS | METAL | COPPER/SILVER | COPPER/SILVER | BLASTX | 117 | 117 | 100 | 96,58 | 117 | KGL71342.1 | Cu(+)/Ag(+) efflux RND transporter periplasmic metallochaperone |
| 522_chromosome | *Phytobacter diazotrophicus* | PD-PT1 | | silB | contig_1 | 2067645 | 2068934 | + | Cu(+)/Ag(+) efflux RND transport | plus | STRESS | METAL | COPPER/SILVER | COPPER/SILVER | BLASTX | 430 | 430 | 100 | 96,28 | 430 | AAD11748.1 | Cu(+)/Ag(+) efflux RND transporter periplasmic adaptor subunit Si |
| 522_chromosome | *Phytobacter diazotrophicus* | PD-PT1 | | silA | contig_1 | 2068948 | 2072091 | + | Cu(+)/Ag(+) efflux RND transport | plus | STRESS | METAL | COPPER/SILVER | COPPER/SILVER | BLASTX | 1048 | 1048 | 100 | 99,33 | 1048 | AAD11749.1 | Cu(+)/Ag(+) efflux RND transporter permease subunit SilA |
| 522_chromosome | *Phytobacter diazotrophicus* | PD-PT1 | | silP | contig_1 | 2072719 | 2075187 | + | Ag(+)-translocating P-type ATPas | plus | STRESS | METAL | SILVER | SILVER | BLASTX | 823 | 824 | 100 | 98,3 | 824 | AAD11750.1 | Ag(+)-translocating P-type ATPase SilP |
| 522_chromosome | *Phytobacter diazotrophicus* | PD-PT1 | | pcoA | contig_1 | 2077172 | 2078986 | + | multicopper oxidase PcoA | plus | STRESS | METAL | COPPER | COPPER | EXACTX | 605 | 605 | 100 | 100 | 605 | CAA58525.1 | multicopper oxidase PcoA |
| 522_chromosome | *Phytobacter diazotrophicus* | PD-PT1 | | pcoB | contig_1 | 2078995 | 2079882 | + | copper-binding protein PcoB | plus | STRESS | METAL | COPPER | COPPER | EXACTX | 296 | 296 | 100 | 100 | 296 | CAA58526.1 | copper-binding protein PcoB |
| 522_chromosome | *Phytobacter diazotrophicus* | PD-PT1 | | pcoC | contig_1 | 2079925 | 2080302 | + | copper resistance system metallc | plus | STRESS | METAL | COPPER | COPPER | EXACTX | 126 | 126 | 100 | 100 | 126 | CAA58527.1 | copper resistance system metallochaperone PcoC |
| 522_chromosome | *Phytobacter diazotrophicus* | PD-PT1 | | pcoD | contig_1 | 2080310 | 2081236 | + | copper resistance inner membrar | plus | STRESS | METAL | COPPER | COPPER | BLASTX | 309 | 309 | 100 | 99,68 | 309 | CAA58528.1 | copper resistance inner membrane protein PcoD |
| 522_chromosome | *Phytobacter diazotrophicus* | PD-PT1 | | pcoR | contig_1 | 2081294 | 2081971 | + | copper response regulator transc | plus | STRESS | METAL | COPPER | COPPER | BLASTX | 226 | 226 | 100 | 99,56 | 226 | CAA58529.1 | copper response regulator transcription factor PcoR |
| 522_chromosome | *Phytobacter diazotrophicus* | PD-PT1 | | pcoS | contig_1 | 2081971 | 2083368 | + | copper resistance membrane spa | plus | STRESS | METAL | COPPER | COPPER | BLASTX | 466 | 466 | 100 | 98,71 | 466 | CAA58530.1 | copper resistance membrane spanning protein PcoS |
| 522_chromosome | *Phytobacter diazotrophicus* | PD-PT1 | | arsC | contig_1 | 2521759 | 2522181 | + | glutaredoxin-dependent arsenate | plus | STRESS | METAL | ARSENIC | ARSENATE | BLASTX | 141 | 141 | 100 | 92,2 | 141 | BAA24824.1 | glutaredoxin-dependent arsenate reductase |
| 522_chromosome | *Phytobacter diazotrophicus* | PD-PT1 | | oqxA | contig_1 | 3222991 | 3224163 | + | multidrug efflux RND transporter | core | AMR | AMR | PHENICOL/QUINOLO | PHENICOL/QUINOL | BLASTX | 391 | 391 | 100 | 90,54 | 391 | WP_002914189. | multidrug efflux RND transporter periplasmic adaptor subunit OqxA |
| 522_chromosome | *Phytobacter diazotrophicus* | PD-PT1 | | oqxB | contig_1 | 3224190 | 3227339 | + | multidrug efflux RND transporter | core | AMR | AMR | PHENICOL/QUINOLO | PHENICOL/QUINOL | BLASTX | 1050 | 1050 | 100 | 97,05 | 1050 | WP_004174783. | multidrug efflux RND transporter permease subunit OqxB5 |
| 522_chromosome | *Phytobacter diazotrophicus* | PD-PT1 | | fieF | contig_1 | 5593951 | 5594826 | - | CDF family cation-efflux transpor | plus | STRESS | METAL | NA | NA | BLASTX | 292 | 300 | 97,33 | 88,36 | 292 | BAE77395.1 | CDF family cation-efflux transporter FieF |
| 522_plasmid | *Phytobacter diazotrophicus* | PD-PT1 | 1 | sul1 | contig_2 | 13457 | 14293 | - | sulfonamide-resistant dihydropter | core | AMR | AMR | SULFONAMIDE | SULFONAMIDE | EXACTX | 279 | 279 | 100 | 100 | 279 | WP_000259031. | sulfonamide-resistant dihydropteroate synthase Sul1 |
| 522_plasmid | *Phytobacter diazotrophicus* | PD-PT1 | 1 | qacE | contig_2 | 14290 | 14574 | - | quaternary ammonium compound | core | STRESS | BIOCIDE | QUATERNARY AMM | QUATERNARY AMM | PARTIALX | 95 | 115 | 82,61 | 95,79 | 95 | WP_000679427. | quaternary ammonium compound efflux SMR transporter QacE de |
| 522_plasmid | *Phytobacter diazotrophicus* | PD-PT1 | 1 | blaDHA-7 | contig_2 | 15870 | 17006 | + | extended-spectrum class C beta- | core | AMR | AMR | BETA-LACTAM | CEPHALOSPORIN | ALLELEX | 379 | 379 | 100 | 100 | 379 | WP_058648119. | extended-spectrum class C beta-lactamase DHA-7 |
| 522_plasmid | *Phytobacter diazotrophicus* | PD-PT1 | 1 | sul1 | contig_2 | 19269 | 20105 | - | sulfonamide-resistant dihydropter | core | AMR | AMR | SULFONAMIDE | SULFONAMIDE | EXACTX | 279 | 279 | 100 | 100 | 279 | WP_000259031. | sulfonamide-resistant dihydropteroate synthase Sul1 |
| 522_plasmid | *Phytobacter diazotrophicus* | PD-PT1 | 1 | qacEdelta1 | contig_2 | 20102 | 20446 | - | quaternary ammonium compound | core | STRESS | BIOCIDE | QUATERNARY AMM | QUATERNARY AMM | ALLELEX | 115 | 115 | 100 | 100 | 115 | WP_000679427. | quaternary ammonium compound efflux SMR transporter QacE de |
| 522_plasmid | *Phytobacter diazotrophicus* | PD-PT1 | 1 | ere(A) | contig_2 | 20632 | 21669 | - | EreA family erythromycin esteras | core | AMR | AMR | MACROLIDE | ERYTHROMYCIN | PARTIALX | 346 | 408 | 84,8 | 100 | 346 | WP_021566672. | EreA family erythromycin esterase |
| 522_plasmid | *Phytobacter diazotrophicus* | PD-PT1 | 1 | arr | contig_2 | 22553 | 22963 | - | NAD(+)--rifampin ADP-ribosyltrar | core | AMR | AMR | RIFAMYCIN | RIFAMYCIN | EXACTX | 137 | 137 | 100 | 100 | 137 | WP_012695486. | NAD(+)--rifampin ADP-ribosyltransferase |
| 522_plasmid | *Phytobacter diazotrophicus* | PD-PT1 | 1 | aac(3)-IIg | contig_2 | 23094 | 23900 | - | aminoglycoside N-acetyltransfera | core | AMR | AMR | AMINOGLYCOSIDE | GENTAMICIN | EXACTX | 269 | 269 | 100 | 100 | 269 | WP_012695485. | aminoglycoside N-acetyltransferase AAC(3)-IIg |
| 522_plasmid | *Phytobacter diazotrophicus* | PD-PT1 | 1 | aac(6')-IIc | contig_2 | 25988 | 26566 | - | aminoglycoside N-acetyltransfera | core | AMR | AMR | AMINOGLYCOSIDE | GENTAMICIN/KANA | EXACTX | 193 | 193 | 100 | 100 | 193 | WP_012695484. | aminoglycoside N-acetyltransferase AAC(6')-IIc |
| 522_plasmid | *Phytobacter diazotrophicus* | PD-PT1 | 1 | merE | contig_2 | 38957 | 39190 | - | broad-spectrum mercury transpor | plus | STRESS | METAL | MERCURY | MERCURY | BLASTX | 78 | 78 | 100 | 96,15 | 78 | AAC38236.1 | broad-spectrum mercury transporter MerE |
| 522_plasmid | *Phytobacter diazotrophicus* | PD-PT1 | 1 | merD | contig_2 | 39190 | 39552 | - | mercury resistance co-regulator M | plus | STRESS | METAL | MERCURY | MERCURY | BLASTX | 121 | 121 | 100 | 90,08 | 121 | AAC38221.1 | mercury resistance co-regulator MerD |
| 522_plasmid | *Phytobacter diazotrophicus* | PD-PT1 | 1 | merA | contig_2 | 39573 | 41255 | - | mercury(II) reductase | plus | STRESS | METAL | MERCURY | MERCURY | BLASTX | 561 | 561 | 100 | 93,05 | 561 | ACU65296.1 | mercury(II) reductase |
| 522_plasmid | *Phytobacter diazotrophicus* | PD-PT1 | 1 | merT | contig_2 | 42041 | 42385 | - | mercuric transport protein MerT | plus | STRESS | METAL | MERCURY | MERCURY | BLASTX | 115 | 116 | 99,14 | 99,13 | 115 | CAA70196.1 | mercuric transport protein MerT |
| 522_plasmid | *Phytobacter diazotrophicus* | PD-PT1 | 1 | merR | contig_2 | 42475 | 42900 | + | mercury resistance transcriptiona | plus | STRESS | METAL | MERCURY | MERCURY | BLASTX | 142 | 144 | 98,61 | 92,96 | 142 | CAA77320.1 | mercury resistance transcriptional regulator MerR |
| 522_plasmid | *Phytobacter diazotrophicus* | PD-PT1 | 1 | blaTEM-1 | contig_2 | 49499 | 50356 | - | broad-spectrum class A beta-lacta | core | AMR | AMR | BETA-LACTAM | BETA-LACTAM | ALLELEX | 286 | 286 | 100 | 100 | 286 | WP_000027057. | broad-spectrum class A beta-lactamase TEM-1 |
| 522_plasmid | *Phytobacter diazotrophicus* | PD-PT1 | 1 | blaSHV-12 | contig_2 | 60323 | 61180 | - | extended-spectrum class A beta-l | core | AMR | AMR | BETA-LACTAM | CEFIDEROCOL/CEF | ALLELEX | 286 | 286 | 100 | 100 | 286 | WP_002904004. | extended-spectrum class A beta-lactamase SHV-12 |
| 5691_chromosome | *Phytobacter ursingii* | Pu-PT4e | | arsR | contig_1 | 978074 | 978424 | + | As(III)-sensing metalloregulatory | plus | STRESS | METAL | ARSENIC | ARSENIC | EXACTX | 117 | 117 | 100 | 100 | 117 | AAB09624.1 | As(III)-sensing metalloregulatory transcriptional repressor ArsR |
| 5691_chromosome | *Phytobacter ursingii* | Pu-PT4e | | arsD | contig_1 | 978475 | 978834 | + | arsenite efflux transporter metallc | plus | STRESS | METAL | ARSENIC | ARSENITE | BLASTX | 120 | 120 | 100 | 98,33 | 120 | AAB09625.1 | arsenite efflux transporter metallochaperone ArsD |
| 5691_chromosome | *Phytobacter ursingii* | Pu-PT4e | | arsA | contig_1 | 978855 | 980603 | + | arsenite efflux transporter ATPase | plus | STRESS | METAL | ARSENIC | ARSENITE | BLASTX | 583 | 583 | 100 | 99,14 | 583 | AAB09626.1 | arsenite efflux transporter ATPase subunit ArsA |
| 5691_chromosome | *Phytobacter ursingii* | Pu-PT4e | | arsB | contig_1 | 980655 | 981941 | + | arsenite efflux transporter membr | plus | STRESS | METAL | ARSENIC | ARSENITE | BLASTX | 429 | 429 | 100 | 98,37 | 429 | BAA24823.1 | arsenite efflux transporter membrane subunit ArsB |
| 5691_chromosome | *Phytobacter ursingii* | Pu-PT4e | | arsC | contig_1 | 981957 | 982379 | + | glutaredoxin-dependent arsenate | plus | STRESS | METAL | ARSENIC | ARSENATE | BLASTX | 141 | 141 | 100 | 99,29 | 141 | AAB09628.1 | glutaredoxin-dependent arsenate reductase |
| 5691_chromosome | *Phytobacter ursingii* | Pu-PT4e | | arsC | contig_1 | 1367892 | 1368314 | - | glutaredoxin-dependent arsenate | plus | STRESS | METAL | ARSENIC | ARSENATE | BLASTX | 141 | 141 | 100 | 99,29 | 141 | AAB09628.1 | glutaredoxin-dependent arsenate reductase |
| 5691_chromosome | *Phytobacter ursingii* | Pu-PT4e | | arsB | contig_1 | 1368330 | 1369616 | - | arsenite efflux transporter membr | plus | STRESS | METAL | ARSENIC | ARSENITE | BLASTX | 429 | 429 | 100 | 98,37 | 429 | BAA24823.1 | arsenite efflux transporter membrane subunit ArsB |
| 5691_chromosome | *Phytobacter ursingii* | Pu-PT4e | | arsA | contig_1 | 1369668 | 1371416 | - | arsenite efflux transporter ATPase | plus | STRESS | METAL | ARSENIC | ARSENITE | BLASTX | 583 | 583 | 100 | 99,14 | 583 | AAB09626.1 | arsenite efflux transporter ATPase subunit ArsA |
| 5691_chromosome | *Phytobacter ursingii* | Pu-PT4e | | arsD | contig_1 | 1371437 | 1371796 | - | arsenite efflux transporter metallc | plus | STRESS | METAL | ARSENIC | ARSENITE | BLASTX | 120 | 120 | 100 | 98,33 | 120 | AAB09625.1 | arsenite efflux transporter metallochaperone ArsD |
| 5691_chromosome | *Phytobacter ursingii* | Pu-PT4e | | arsR | contig_1 | 1371847 | 1372197 | - | As(III)-sensing metalloregulatory | plus | STRESS | METAL | ARSENIC | ARSENIC | EXACTX | 117 | 117 | 100 | 100 | 117 | AAB09624.1 | As(III)-sensing metalloregulatory transcriptional repressor ArsR |
| 5691_chromosome | *Phytobacter ursingii* | Pu-PT4e | | hsp20 | contig_1 | 2544466 | 2545032 | + | small heat shock protein sHSP20 | plus | STRESS | HEAT | NA | NA | EXACTX | 189 | 189 | 100 | 100 | 189 | CDY80020.1 | small heat shock protein sHSP20 |
| 5691_chromosome | *Phytobacter ursingii* | Pu-PT4e | | clpK | contig_1 | 2545141 | 2547927 | + | heat shock survival AAA family AT | plus | STRESS | HEAT | NA | NA | BLASTX | 929 | 949 | 97,89 | 99,25 | 929 | ASF80763.1 | heat shock survival AAA family ATPase ClpK |
| 5691_chromosome | *Phytobacter ursingii* | Pu-PT4e | | fieF | contig_1 | 4256031 | 4256903 | + | CDF family cation-efflux transpor | plus | STRESS | METAL | NA | NA | BLASTX | 291 | 300 | 97 | 87,97 | 291 | BAB89353.1 | CDF family cation-efflux transporter FieF |
| 5691_plasmid_1 | *Phytobacter ursingii* | Pu-PT4e | 11 | aac(3)-IIe | contig_2 | 7375 | 8232 | - | aminoglycoside N-acetyltransfera | core | AMR | AMR | AMINOGLYCOSIDE | GENTAMICIN | EXACTX | 286 | 286 | 100 | 100 | 286 | WP_000557452. | aminoglycoside N-acetyltransferase AAC(3)-IIe |

| | | | | | | | | | | | | | | | | | | | | | | |
|---|---|---|---|---|---|---|---|---|---|---|---|---|---|---|---|---|---|---|---|---|---|---|
| 5691_plasmid_1 | *Phytobacter ursingii* | Pu-PT4e | 11 | blaTEM | contig_2 | 8377 | 9231 | - | TEM family class A beta-lactamas | core | AMR | AMR | BETA-LACTAM | BETA-LACTAM | BLASTX | 285 | 286 | 100 | 99,65 | 286 | WP_000027057. | broad-spectrum class A beta-lactamase TEM-1 |
| 5691_plasmid_1 | *Phytobacter ursingii* | Pu-PT4e | 11 | merR | contig_2 | 15056 | 15487 | - | mercury resistance transcriptiona | plus | STRESS | METAL | MERCURY | MERCURY | BLASTX | 144 | 144 | 100 | 93,75 | 144 | CAA77320.1 | mercury resistance transcriptional regulator MerR |
| 5691_plasmid_1 | *Phytobacter ursingii* | Pu-PT4e | 11 | merT | contig_2 | 15559 | 15906 | + | mercuric transport protein MerT | plus | STRESS | METAL | MERCURY | MERCURY | EXACTX | 116 | 116 | 100 | 100 | 116 | AAB59075.1 | mercuric transport protein MerT |
| 5691_plasmid_1 | *Phytobacter ursingii* | Pu-PT4e | 11 | merP | contig_2 | 15923 | 16195 | + | mercury resistance system peripl | plus | STRESS | METAL | MERCURY | MERCURY | BLASTX | 91 | 91 | 100 | 90,11 | 91 | AAC38219.1 | mercury resistance system periplasmic binding protein MerP |
| 5691_plasmid_1 | *Phytobacter ursingii* | Pu-PT4e | 11 | merC | contig_2 | 16234 | 16653 | + | organomercurial transporter MerC | plus | STRESS | METAL | MERCURY | ORGANOMERCURY | EXACTX | 140 | 140 | 100 | 100 | 140 | AAC33908.1 | organomercurial transporter MerC |
| 5691_plasmid_1 | *Phytobacter ursingii* | Pu-PT4e | 11 | aph(3')-Ia | contig_2 | 23071 | 23883 | - | aminoglycoside O-phosphotransf | core | AMR | AMR | AMINOGLYCOSIDE | KANAMYCIN | BLASTX | 271 | 271 | 100 | 99,26 | 271 | WP_000018329. | aminoglycoside O-phosphotransferase APH(3')-Ia |
| 5691_plasmid_1 | *Phytobacter ursingii* | Pu-PT4e | 11 | blaTEM | contig_2 | 147768 | 148622 | + | TEM family class A beta-lactamas | core | AMR | AMR | BETA-LACTAM | BETA-LACTAM | BLASTX | 285 | 286 | 100 | 99,65 | 286 | WP_000027057. | broad-spectrum class A beta-lactamase TEM-1 |
| 5691_plasmid_1 | *Phytobacter ursingii* | Pu-PT4e | 11 | aac(3)-IIe | contig_2 | 148767 | 149624 | + | aminoglycoside N-acetyltransfera | core | AMR | AMR | AMINOGLYCOSIDE | GENTAMICIN | EXACTX | 286 | 286 | 100 | 100 | 286 | WP_000557452. | aminoglycoside N-acetyltransferase AAC(3)-IIe |
| 5691_plasmid_1 | *Phytobacter ursingii* | Pu-PT4e | 11 | pcoS | contig_2 | 173362 | 174759 | - | copper resistance membrane spa | plus | STRESS | METAL | COPPER | COPPER | BLASTX | 466 | 466 | 100 | 98,71 | 466 | CAA58530.1 | copper resistance membrane spanning protein PcoS |
| 5691_plasmid_1 | *Phytobacter ursingii* | Pu-PT4e | 11 | pcoR | contig_2 | 174759 | 175436 | - | copper response regulator transc | plus | STRESS | METAL | COPPER | COPPER | EXACTX | 226 | 226 | 100 | 100 | 226 | CAA58529.1 | copper response regulator transcription factor PcoR |
| 5691_plasmid_1 | *Phytobacter ursingii* | Pu-PT4e | 11 | pcoD | contig_2 | 175494 | 176420 | - | copper resistance inner membran | plus | STRESS | METAL | COPPER | COPPER | EXACTX | 309 | 309 | 100 | 100 | 309 | CAA58528.1 | copper resistance inner membrane protein PcoD |
| 5691_plasmid_1 | *Phytobacter ursingii* | Pu-PT4e | 11 | pcoC | contig_2 | 176428 | 176805 | - | copper resistance system metallo | plus | STRESS | METAL | COPPER | COPPER | EXACTX | 126 | 126 | 100 | 100 | 126 | CAA58527.1 | copper resistance system metallochaperone PcoC |
| 5691_plasmid_1 | *Phytobacter ursingii* | Pu-PT4e | 11 | pcoB | contig_2 | 176848 | 177735 | - | copper-binding protein PcoB | plus | STRESS | METAL | COPPER | COPPER | BLASTX | 296 | 296 | 100 | 99,66 | 296 | CAA58526.1 | copper-binding protein PcoB |
| 5691_plasmid_1 | *Phytobacter ursingii* | Pu-PT4e | 11 | pcoA | contig_2 | 177744 | 179558 | - | multicopper oxidase PcoA | plus | STRESS | METAL | COPPER | COPPER | EXACTX | 605 | 605 | 100 | 100 | 605 | CAA58525.1 | multicopper oxidase PcoA |
| 5691_plasmid_1 | *Phytobacter ursingii* | Pu-PT4e | 11 | silP | contig_2 | 181543 | 184011 | - | Ag(+)-translocating P-type ATPas | plus | STRESS | METAL | SILVER | SILVER | BLASTX | 823 | 824 | 100 | 98,54 | 824 | AAD11750.1 | Ag(+)-translocating P-type ATPase SilP |
| 5691_plasmid_1 | *Phytobacter ursingii* | Pu-PT4e | 11 | silA | contig_2 | 184639 | 187782 | - | Cu(+)/Ag(+) efflux RND transport | plus | STRESS | METAL | COPPER/SILVER | COPPER/SILVER | BLASTX | 1048 | 1048 | 100 | 99,14 | 1048 | AAD11749.1 | Cu(+)/Ag(+) efflux RND transporter permease subunit SilA |
| 5691_plasmid_1 | *Phytobacter ursingii* | Pu-PT4e | 11 | silB | contig_2 | 187796 | 189085 | - | Cu(+)/Ag(+) efflux RND transport | plus | STRESS | METAL | COPPER/SILVER | COPPER/SILVER | BLASTX | 430 | 430 | 100 | 95,81 | 430 | AAD11748.1 | Cu(+)/Ag(+) efflux RND transporter periplasmic adaptor subunit Si |
| 5691_plasmid_1 | *Phytobacter ursingii* | Pu-PT4e | 11 | silF | contig_2 | 189202 | 189552 | - | Cu(+)/Ag(+) efflux RND transport | plus | STRESS | METAL | COPPER/SILVER | COPPER/SILVER | BLASTX | 117 | 117 | 100 | 96,58 | 117 | KGL71342.1 | Cu(+)/Ag(+) efflux RND transporter periplasmic metallochaperone |
| 5691_plasmid_1 | *Phytobacter ursingii* | Pu-PT4e | 11 | silC | contig_2 | 189585 | 190967 | - | Cu(+)/Ag(+) efflux RND transport | plus | STRESS | METAL | COPPER/SILVER | COPPER/SILVER | BLASTX | 461 | 461 | 100 | 96,96 | 461 | SPD-PT96884.1 | Cu(+)/Ag(+) efflux RND transporter outer membrane channel SilC |
| 5691_plasmid_1 | *Phytobacter ursingii* | Pu-PT4e | 11 | silR | contig_2 | 191156 | 191833 | + | copper/silver response regulator | plus | STRESS | METAL | COPPER/SILVER | COPPER/SILVER | BLASTX | 226 | 226 | 100 | 97,79 | 226 | SPD-PT96883.1 | copper/silver response regulator transcription factor SilR |
| 5691_plasmid_1 | *Phytobacter ursingii* | Pu-PT4e | 11 | silS | contig_2 | 191829 | 193283 | + | copper/silver sensor histidine kina | plus | STRESS | METAL | COPPER/SILVER | COPPER/SILVER | BLASTX | 485 | 491 | 98,78 | 98,14 | 485 | SPD-PT96882.1 | copper/silver sensor histidine kinase SilS |
| 5691_plasmid_1 | *Phytobacter ursingii* | Pu-PT4e | 11 | merR | contig_2 | 235950 | 236375 | - | mercury resistance transcriptiona | plus | STRESS | METAL | MERCURY | MERCURY | BLASTX | 142 | 144 | 98,61 | 92,96 | 142 | CAA77320.1 | mercury resistance transcriptional regulator MerR |
| 5691_plasmid_1 | *Phytobacter ursingii* | Pu-PT4e | 11 | merT | contig_2 | 236480 | 236824 | + | mercuric transport protein MerT | plus | STRESS | METAL | MERCURY | MERCURY | BLASTX | 115 | 116 | 99,14 | 99,13 | 115 | CAA70196.1 | mercuric transport protein MerT |
| 5691_plasmid_1 | *Phytobacter ursingii* | Pu-PT4e | 11 | merA | contig_2 | 237610 | 239292 | + | mercury(II) reductase | plus | STRESS | METAL | MERCURY | MERCURY | BLASTX | 561 | 561 | 100 | 93,23 | 561 | ACU65296.1 | mercury(II) reductase |
| 5691_plasmid_1 | *Phytobacter ursingii* | Pu-PT4e | 11 | merD | contig_2 | 239313 | 239675 | + | mercury resistance co-regulator M | plus | STRESS | METAL | MERCURY | MERCURY | BLASTX | 121 | 121 | 100 | 90,08 | 121 | AAC38221.1 | mercury resistance co-regulator MerD |
| 5691_plasmid_1 | *Phytobacter ursingii* | Pu-PT4e | 11 | merE | contig_2 | 239675 | 239908 | + | broad-spectrum mercury transpor | plus | STRESS | METAL | MERCURY | MERCURY | BLASTX | 78 | 78 | 100 | 96,15 | 78 | AAC38236.1 | broad-spectrum mercury transporter MerE |
| 5901_chromosome | *Phytobacter ursingii* | Pu-PT4h | | clpK | contig_2 | 1621583 | 1624369 | - | heat shock survival AAA family AT | plus | STRESS | HEAT | NA | NA | BLASTX | 929 | 949 | 97,89 | 99,25 | 929 | ASF80763.1 | heat shock survival AAA family ATPase ClpK |
| 5901_chromosome | *Phytobacter ursingii* | Pu-PT4h | | hsp20 | contig_2 | 1624478 | 1625044 | - | small heat shock protein sHSP20 | plus | STRESS | HEAT | NA | NA | EXACTX | 189 | 189 | 100 | 100 | 189 | CDY80020.1 | small heat shock protein sHSP20 |
| 5901_chromosome | *Phytobacter ursingii* | Pu-PT4h | | arsC | contig_2 | 1889755 | 1890177 | - | glutaredoxin-dependent arsenate | plus | STRESS | METAL | ARSENIC | ARSENATE | BLASTX | 141 | 141 | 100 | 99,29 | 141 | AAB09628.1 | glutaredoxin-dependent arsenate reductase |
| 5901_chromosome | *Phytobacter ursingii* | Pu-PT4h | | arsB | contig_2 | 1890193 | 1891479 | - | arsenite efflux transporter membr | plus | STRESS | METAL | ARSENIC | ARSENITE | BLASTX | 429 | 429 | 100 | 98,37 | 429 | BAA24823.1 | arsenite efflux transporter membrane subunit ArsB |
| 5901_chromosome | *Phytobacter ursingii* | Pu-PT4h | | arsA | contig_2 | 1891531 | 1893279 | - | arsenite efflux transporter ATPase | plus | STRESS | METAL | ARSENIC | ARSENITE | BLASTX | 583 | 583 | 100 | 99,14 | 583 | AAB09626.1 | arsenite efflux transporter ATPase subunit ArsA |
| 5901_chromosome | *Phytobacter ursingii* | Pu-PT4h | | arsD | contig_2 | 1893300 | 1893659 | - | arsenite efflux transporter metallo | plus | STRESS | METAL | ARSENIC | ARSENITE | BLASTX | 120 | 120 | 100 | 98,33 | 120 | AAB09625.1 | arsenite efflux transporter metallochaperone ArsD |
| 5901_chromosome | *Phytobacter ursingii* | Pu-PT4h | | arsR | contig_2 | 1893710 | 1894060 | - | As(III)-sensing metalloregulatory | plus | STRESS | METAL | ARSENIC | ARSENIC | EXACTX | 117 | 117 | 100 | 100 | 117 | AAB09624.1 | As(III)-sensing metalloregulatory transcriptional repressor ArsR |
| 5901_chromosome | *Phytobacter ursingii* | Pu-PT4h | | arsR | contig_2 | 2791655 | 2792005 | + | As(III)-sensing metalloregulatory | plus | STRESS | METAL | ARSENIC | ARSENIC | EXACTX | 117 | 117 | 100 | 100 | 117 | AAB09624.1 | As(III)-sensing metalloregulatory transcriptional repressor ArsR |
| 5901_chromosome | *Phytobacter ursingii* | Pu-PT4h | | arsD | contig_2 | 2792056 | 2792415 | + | arsenite efflux transporter metallo | plus | STRESS | METAL | ARSENIC | ARSENITE | BLASTX | 120 | 120 | 100 | 98,33 | 120 | AAB09625.1 | arsenite efflux transporter metallochaperone ArsD |
| 5901_chromosome | *Phytobacter ursingii* | Pu-PT4h | | arsA | contig_2 | 2792436 | 2794184 | + | arsenite efflux transporter ATPase | plus | STRESS | METAL | ARSENIC | ARSENITE | BLASTX | 583 | 583 | 100 | 99,14 | 583 | AAB09626.1 | arsenite efflux transporter ATPase subunit ArsA |
| 5901_chromosome | *Phytobacter ursingii* | Pu-PT4h | | arsB | contig_2 | 2794236 | 2795522 | + | arsenite efflux transporter membr | plus | STRESS | METAL | ARSENIC | ARSENITE | BLASTX | 429 | 429 | 100 | 98,37 | 429 | BAA24823.1 | arsenite efflux transporter membrane subunit ArsB |
| 5901_chromosome | *Phytobacter ursingii* | Pu-PT4h | | arsC | contig_2 | 2795538 | 2795960 | + | glutaredoxin-dependent arsenate | plus | STRESS | METAL | ARSENIC | ARSENATE | BLASTX | 141 | 141 | 100 | 99,29 | 141 | AAB09628.1 | glutaredoxin-dependent arsenate reductase |
| 5901_chromosome | *Phytobacter ursingii* | Pu-PT4h | | fieF | contig_2 | 5426447 | 5427319 | - | CDF family cation-efflux transpor | plus | STRESS | METAL | NA | NA | BLASTX | 291 | 300 | 97 | 87,97 | 291 | BAB89353.1 | CDF family cation-efflux transporter FieF |
| 5901_plasmid_AA919 | *Phytobacter ursingii* | Pu-PT4h | 45 | ant(2")-Ia | contig_4 | 30183 | 30713 | + | aminoglycoside nucleotidyltransfe | core | AMR | AMR | AMINOGLYCOSIDE | GENTAMICIN/KANA | EXACTX | 177 | 177 | 100 | 100 | 177 | WP_000381802. | aminoglycoside nucleotidyltransferase ANT(2")-Ia |
| 5901_plasmid_AA919 | *Phytobacter ursingii* | Pu-PT4h | 45 | qacEdelta1 | contig_4 | 30873 | 31217 | + | quaternary ammonium compound | core | STRESS | BIOCIDE | QUATERNARY AMM | QUATERNARY AMM | ALLELEX | 115 | 115 | 100 | 100 | 115 | WP_000679427. | quaternary ammonium compound efflux SMR transporter QacE de |
| 5901_plasmid_AA919 | *Phytobacter ursingii* | Pu-PT4h | 45 | sul1 | contig_4 | 31214 | 32050 | + | sulfonamide-resistant dihydropter | core | AMR | AMR | SULFONAMIDE | SULFONAMIDE | EXACTX | 279 | 279 | 100 | 100 | 279 | WP_000259031. | sulfonamide-resistant dihydropteroate synthase Sul1 |
| 5901_plasmid_AA919 | *Phytobacter ursingii* | Pu-PT4h | 45 | arsC | contig_4 | 47835 | 48257 | - | glutaredoxin-dependent arsenate | plus | STRESS | METAL | ARSENIC | ARSENATE | BLASTX | 141 | 141 | 100 | 99,29 | 141 | AAB09628.1 | glutaredoxin-dependent arsenate reductase |
| 5901_plasmid_AA919 | *Phytobacter ursingii* | Pu-PT4h | 45 | arsB | contig_4 | 48273 | 49559 | - | arsenite efflux transporter membr | plus | STRESS | METAL | ARSENIC | ARSENITE | BLASTX | 429 | 429 | 100 | 98,37 | 429 | BAA24823.1 | arsenite efflux transporter membrane subunit ArsB |
| 5901_plasmid_AA919 | *Phytobacter ursingii* | Pu-PT4h | 45 | arsA | contig_4 | 49611 | 51359 | - | arsenite efflux transporter ATPase | plus | STRESS | METAL | ARSENIC | ARSENITE | BLASTX | 583 | 583 | 100 | 99,14 | 583 | AAB09626.1 | arsenite efflux transporter ATPase subunit ArsA |
| 5901_plasmid_AA919 | *Phytobacter ursingii* | Pu-PT4h | 45 | arsD | contig_4 | 51380 | 51739 | - | arsenite efflux transporter metallo | plus | STRESS | METAL | ARSENIC | ARSENITE | BLASTX | 120 | 120 | 100 | 98,33 | 120 | AAB09625.1 | arsenite efflux transporter metallochaperone ArsD |
| 5901_plasmid_AA919 | *Phytobacter ursingii* | Pu-PT4h | 45 | arsR | contig_4 | 51790 | 52140 | - | As(III)-sensing metalloregulatory | plus | STRESS | METAL | ARSENIC | ARSENIC | EXACTX | 117 | 117 | 100 | 100 | 117 | AAB09624.1 | As(III)-sensing metalloregulatory transcriptional repressor ArsR |
| 5901_plasmid_AA919 | *Phytobacter ursingii* | Pu-PT4h | 45 | merR | contig_4 | 57636 | 58067 | - | mercury resistance transcriptiona | plus | STRESS | METAL | MERCURY | MERCURY | EXACTX | 144 | 144 | 100 | 100 | 144 | CAA77320.1 | mercury resistance transcriptional regulator MerR |
| 5901_plasmid_AA919 | *Phytobacter ursingii* | Pu-PT4h | 45 | merT | contig_4 | 58139 | 58486 | + | mercuric transport protein MerT | plus | STRESS | METAL | MERCURY | MERCURY | BLASTX | 116 | 116 | 100 | 93,97 | 116 | CAA70196.1 | mercuric transport protein MerT |
| 5901_plasmid_AA919 | *Phytobacter ursingii* | Pu-PT4h | 45 | merP | contig_4 | 58502 | 58774 | + | mercury resistance system peripl | plus | STRESS | METAL | MERCURY | MERCURY | EXACTX | 91 | 91 | 100 | 100 | 91 | AAC38219.1 | mercury resistance system periplasmic binding protein MerP |
| 5901_plasmid_AA919 | *Phytobacter ursingii* | Pu-PT4h | 45 | merA | contig_4 | 58849 | 60531 | + | mercury(II) reductase | plus | STRESS | METAL | MERCURY | MERCURY | BLASTX | 561 | 561 | 100 | 98,57 | 561 | AAC38220.1 | mercury(II) reductase |
| 5901_plasmid_AA919 | *Phytobacter ursingii* | Pu-PT4h | 45 | merD | contig_4 | 60552 | 60914 | + | mercury resistance co-regulator M | plus | STRESS | METAL | MERCURY | MERCURY | EXACTX | 121 | 121 | 100 | 100 | 121 | ABF13034.1 | mercury resistance co-regulator MerD |
| 5901_plasmid_AA919 | *Phytobacter ursingii* | Pu-PT4h | 45 | merE | contig_4 | 60914 | 61147 | + | broad-spectrum mercury transpor | plus | STRESS | METAL | MERCURY | MERCURY | EXACTX | 78 | 78 | 100 | 100 | 78 | CAA77325.1 | broad-spectrum mercury transporter MerE |
| 5901_plasmid_AA919 | *Phytobacter ursingii* | Pu-PT4h | 45 | aph(6)-Id | contig_4 | 63203 | 64036 | - | aminoglycoside O-phosphotransf | core | AMR | AMR | AMINOGLYCOSIDE | STREPTOMYCIN | EXACTX | 278 | 278 | 100 | 100 | 278 | WP_000480968. | aminoglycoside O-phosphotransferase APH(6)-Id |
| 5901_plasmid_AA919 | *Phytobacter ursingii* | Pu-PT4h | 45 | aph(3'')-Ib | contig_4 | 64039 | 64839 | - | aminoglycoside O-phosphotransf | core | AMR | AMR | AMINOGLYCOSIDE | STREPTOMYCIN | EXACTX | 267 | 267 | 100 | 100 | 267 | WP_001082319. | aminoglycoside O-phosphotransferase APH(3'')-Ib |
| 5901_plasmid_AA919 | *Phytobacter ursingii* | Pu-PT4h | 45 | aph(3')-Ia | contig_4 | 67589 | 68401 | + | aminoglycoside O-phosphotransf | core | AMR | AMR | AMINOGLYCOSIDE | KANAMYCIN | EXACTX | 271 | 271 | 100 | 100 | 271 | WP_000018326. | aminoglycoside O-phosphotransferase APH(3')-Ia |
| 5901_plasmid_AA831_1 | *Phytobacter ursingii* | Pu-PT4h | 9 | pcoS | contig_1 | 27577 | 28974 | - | copper resistance membrane spa | plus | STRESS | METAL | COPPER | COPPER | BLASTX | 466 | 466 | 100 | 98,71 | 466 | CAA58530.1 | copper resistance membrane spanning protein PcoS |
| 5901_plasmid_AA831_1 | *Phytobacter ursingii* | Pu-PT4h | 9 | pcoR | contig_1 | 28974 | 29651 | - | copper response regulator transc | plus | STRESS | METAL | COPPER | COPPER | EXACTX | 226 | 226 | 100 | 100 | 226 | CAA58529.1 | copper response regulator transcription factor PcoR |
| 5901_plasmid_AA831_1 | *Phytobacter ursingii* | Pu-PT4h | 9 | pcoD | contig_1 | 29709 | 30635 | - | copper resistance inner membran | plus | STRESS | METAL | COPPER | COPPER | EXACTX | 309 | 309 | 100 | 100 | 309 | CAA58528.1 | copper resistance inner membrane protein PcoD |
| 5901_plasmid_AA831_1 | *Phytobacter ursingii* | Pu-PT4h | 9 | pcoC | contig_1 | 30643 | 31020 | - | copper resistance system metallo | plus | STRESS | METAL | COPPER | COPPER | EXACTX | 126 | 126 | 100 | 100 | 126 | CAA58527.1 | copper resistance system metallochaperone PcoC |
| 5901_plasmid_AA831_1 | *Phytobacter ursingii* | Pu-PT4h | 9 | pcoB | contig_1 | 31063 | 31950 | - | copper-binding protein PcoB | plus | STRESS | METAL | COPPER | COPPER | BLASTX | 296 | 296 | 100 | 99,66 | 296 | CAA58526.1 | copper-binding protein PcoB |
| 5901_plasmid_AA831_1 | *Phytobacter ursingii* | Pu-PT4h | 9 | pcoA | contig_1 | 31959 | 33773 | - | multicopper oxidase PcoA | plus | STRESS | METAL | COPPER | COPPER | EXACTX | 605 | 605 | 100 | 100 | 605 | CAA58525.1 | multicopper oxidase PcoA |
| 5901_plasmid_AA831_1 | *Phytobacter ursingii* | Pu-PT4h | 9 | silP | contig_1 | 35758 | 38226 | - | Ag(+)-translocating P-type ATPas | plus | STRESS | METAL | SILVER | SILVER | BLASTX | 823 | 824 | 100 | 98,54 | 824 | AAD11750.1 | Ag(+)-translocating P-type ATPase SilP |
| 5901_plasmid_AA831_1 | *Phytobacter ursingii* | Pu-PT4h | 9 | silA | contig_1 | 38854 | 41997 | - | Cu(+)/Ag(+) efflux RND transport | plus | STRESS | METAL | COPPER/SILVER | COPPER/SILVER | BLASTX | 1048 | 1048 | 100 | 99,14 | 1048 | AAD11749.1 | Cu(+)/Ag(+) efflux RND transporter permease subunit SilA |
| 5901_plasmid_AA831_1 | *Phytobacter ursingii* | Pu-PT4h | 9 | silB | contig_1 | 42011 | 43300 | - | Cu(+)/Ag(+) efflux RND transport | plus | STRESS | METAL | COPPER/SILVER | COPPER/SILVER | BLASTX | 430 | 430 | 100 | 96,05 | 430 | AAD11748.1 | Cu(+)/Ag(+) efflux RND transporter periplasmic adaptor subunit Si |
| 5901_plasmid_AA831_1 | *Phytobacter ursingii* | Pu-PT4h | 9 | silF | contig_1 | 43417 | 43767 | - | Cu(+)/Ag(+) efflux RND transport | plus | STRESS | METAL | COPPER/SILVER | COPPER/SILVER | BLASTX | 117 | 117 | 100 | 96,58 | 117 | KGL71342.1 | Cu(+)/Ag(+) efflux RND transporter periplasmic metallochaperone |
| 5901_plasmid_AA831_1 | *Phytobacter ursingii* | Pu-PT4h | 9 | silC | contig_1 | 43800 | 45182 | - | Cu(+)/Ag(+) efflux RND transport | plus | STRESS | METAL | COPPER/SILVER | COPPER/SILVER | BLASTX | 461 | 461 | 100 | 96,96 | 461 | SPD-PT96884.1 | Cu(+)/Ag(+) efflux RND transporter outer membrane channel SilC |
| 5901_plasmid_AA831_1 | *Phytobacter ursingii* | Pu-PT4h | 9 | silR | contig_1 | 45371 | 46048 | + | copper/silver response regulator | plus | STRESS | METAL | COPPER/SILVER | COPPER/SILVER | BLASTX | 226 | 226 | 100 | 97,79 | 226 | SPD-PT96883.1 | copper/silver response regulator transcription factor SilR |
| 5901_plasmid_AA831_1 | *Phytobacter ursingii* | Pu-PT4h | 9 | silS | contig_1 | 46044 | 47498 | + | copper/silver sensor histidine kina | plus | STRESS | METAL | COPPER/SILVER | COPPER/SILVER | BLASTX | 485 | 491 | 98,78 | 98,14 | 485 | SPD-PT96882.1 | copper/silver sensor histidine kinase SilS |
| 5901_plasmid_AA831_1 | *Phytobacter ursingii* | Pu-PT4h | 9 | merR | contig_1 | 90373 | 90798 | - | mercury resistance transcriptiona | plus | STRESS | METAL | MERCURY | MERCURY | BLASTX | 142 | 144 | 98,61 | 92,96 | 142 | CAA77320.1 | mercury resistance transcriptional regulator MerR |
| 5901_plasmid_AA831_1 | *Phytobacter ursingii* | Pu-PT4h | 9 | merT | contig_1 | 90903 | 91247 | + | mercuric transport protein MerT | plus | STRESS | METAL | MERCURY | MERCURY | BLASTX | 115 | 116 | 99,14 | 99,13 | 115 | CAA70196.1 | mercuric transport protein MerT |
| 5901_plasmid_AA831_1 | *Phytobacter ursingii* | Pu-PT4h | 9 | merA | contig_1 | 92033 | 93715 | + | mercury(II) reductase | plus | STRESS | METAL | MERCURY | MERCURY | BLASTX | 561 | 561 | 100 | 93,23 | 561 | ACU65296.1 | mercury(II) reductase |
| 5901_plasmid_AA831_1 | *Phytobacter ursingii* | Pu-PT4h | 9 | merD | contig_1 | 93736 | 94098 | + | mercury resistance co-regulator M | plus | STRESS | METAL | MERCURY | MERCURY | BLASTX | 121 | 121 | 100 | 90,08 | 121 | AAC38221.1 | mercury resistance co-regulator MerD |
| 5901_plasmid_AA831_1 | *Phytobacter ursingii* | Pu-PT4h | 9 | merE | contig_1 | 94098 | 94331 | + | broad-spectrum mercury transpor | plus | STRESS | METAL | MERCURY | MERCURY | BLASTX | 78 | 78 | 100 | 96,15 | 78 | AAC38236.1 | broad-spectrum mercury transporter MerE |
| 5901_plasmid_AA831_1 | *Phytobacter ursingii* | Pu-PT4h | 9 | arsR | contig_1 | 108977 | 109327 | + | As(III)-sensing metalloregulatory | plus | STRESS | METAL | ARSENIC | ARSENIC | EXACTX | 117 | 117 | 100 | 100 | 117 | AAB09624.1 | As(III)-sensing metalloregulatory transcriptional repressor ArsR |
| 5901_plasmid_AA831_1 | *Phytobacter ursingii* | Pu-PT4h | 9 | arsD | contig_1 | 109378 | 109737 | + | arsenite efflux transporter metallo | plus | STRESS | METAL | ARSENIC | ARSENITE | BLASTX | 120 | 120 | 100 | 98,33 | 120 | AAB09625.1 | arsenite efflux transporter metallochaperone ArsD |
| 5901_plasmid_AA831_1 | *Phytobacter ursingii* | Pu-PT4h | 9 | arsA | contig_1 | 109758 | 111506 | + | arsenite efflux transporter ATPase | plus | STRESS | METAL | ARSENIC | ARSENITE | BLASTX | 583 | 583 | 100 | 99,14 | 583 | AAB09626.1 | arsenite efflux transporter ATPase subunit ArsA |
| 5901_plasmid_AA831_1 | *Phytobacter ursingii* | Pu-PT4h | 9 | arsB | contig_1 | 111558 | 112844 | + | arsenite efflux transporter membr | plus | STRESS | METAL | ARSENIC | ARSENITE | BLASTX | 429 | 429 | 100 | 98,37 | 429 | BAA24823.1 | arsenite efflux transporter membrane subunit ArsB |
| 5901_plasmid_AA831_1 | *Phytobacter ursingii* | Pu-PT4h | 9 | arsC | contig_1 | 112860 | 113282 | + | glutaredoxin-dependent arsenate | plus | STRESS | METAL | ARSENIC | ARSENATE | BLASTX | 141 | 141 | 100 | 99,29 | 141 | AAB09628.1 | glutaredoxin-dependent arsenate reductase |
| 5901_plasmid_AA831_2 | *Phytobacter ursingii* | Pu-PT4h | 46 | arsR | contig_3 | 4931 | 5281 | + | As(III)-sensing metalloregulatory | plus | STRESS | METAL | ARSENIC | ARSENIC | EXACTX | 117 | 117 | 100 | 100 | 117 | AAB09624.1 | As(III)-sensing metalloregulatory transcriptional repressor ArsR |
| 5901_plasmid_AA831_2 | *Phytobacter ursingii* | Pu-PT4h | 46 | arsD | contig_3 | 5332 | 5691 | + | arsenite efflux transporter metallo | plus | STRESS | METAL | ARSENIC | ARSENITE | BLASTX | 120 | 120 | 100 | 98,33 | 120 | AAB09625.1 | arsenite efflux transporter metallochaperone ArsD |
| 5901_plasmid_AA831_2 | *Phytobacter ursingii* | Pu-PT4h | 46 | arsA | contig_3 | 5712 | 7460 | + | arsenite efflux transporter ATPase | plus | STRESS | METAL | ARSENIC | ARSENITE | BLASTX | 583 | 583 | 100 | 99,14 | 583 | AAB09626.1 | arsenite efflux transporter ATPase subunit ArsA |
| 5901_plasmid_AA831_2 | *Phytobacter ursingii* | Pu-PT4h | 46 | arsB | contig_3 | 7512 | 8798 | + | arsenite efflux transporter membr | plus | STRESS | METAL | ARSENIC | ARSENITE | BLASTX | 429 | 429 | 100 | 98,37 | 429 | BAA24823.1 | arsenite efflux transporter membrane subunit ArsB |
| 5901_plasmid_AA831_2 | *Phytobacter ursingii* | Pu-PT4h | 46 | arsC | contig_3 | 8814 | 9236 | + | glutaredoxin-dependent arsenate | plus | STRESS | METAL | ARSENIC | ARSENATE | BLASTX | 141 | 141 | 100 | 99,29 | 141 | AAB09628.1 | glutaredoxin-dependent arsenate reductase |
| 6322_chromosome | *Phytobacter diazotrophicus* | PD-PT1 | | pcoS | S13865_KC:i:1734711 | 993 | 2390 | - | copper resistance membrane spa | plus | STRESS | METAL | COPPER | COPPER | BLASTX | 466 | 466 | 100 | 98,71 | 466 | CAA58530.1 | copper resistance membrane spanning protein PcoS |
| 6322_chromosome | *Phytobacter diazotrophicus* | PD-PT1 | | pcoR | S13865_KC:i:1734711 | 2390 | 3067 | - | copper response regulator transc | plus | STRESS | METAL | COPPER | COPPER | BLASTX | 226 | 226 | 100 | 99,56 | 226 | CAA58529.1 | copper response regulator transcription factor PcoR |
| 6322_chromosome | *Phytobacter diazotrophicus* | PD-PT1 | | pcoD | S13865_KC:i:1734711 | 3125 | 4051 | - | copper resistance inner membran | plus | STRESS | METAL | COPPER | COPPER | BLASTX | 309 | 309 | 100 | 99,68 | 309 | CAA58528.1 | copper resistance inner membrane protein PcoD |
| 6322_chromosome | *Phytobacter diazotrophicus* | PD-PT1 | | pcoC | S13865_KC:i:1734711 | 4059 | 4436 | - | copper resistance system metallo | plus | STRESS | METAL | COPPER | COPPER | EXACTX | 126 | 126 | 100 | 100 | 126 | CAA58527.1 | copper resistance system metallochaperone PcoC |
| 6322_chromosome | *Phytobacter diazotrophicus* | PD-PT1 | | pcoB | S13865_KC:i:1734711 | 4479 | 5366 | - | copper-binding protein PcoB | plus | STRESS | METAL | COPPER | COPPER | EXACTX | 296 | 296 | 100 | 100 | 296 | CAA58526.1 | copper-binding protein PcoB |
| 6322_chromosome | *Phytobacter diazotrophicus* | PD-PT1 | | pcoA | S13865_KC:i:1734711 | 5375 | 7189 | - | multicopper oxidase PcoA | plus | STRESS | METAL | COPPER | COPPER | EXACTX | 605 | 605 | 100 | 100 | 605 | CAA58525.1 | multicopper oxidase PcoA |
| 6322_chromosome | *Phytobacter diazotrophicus* | PD-PT1 | | silP | S13865_KC:i:1734711 | 9174 | 11642 | - | Ag(+)-translocating P-type ATPas | plus | STRESS | METAL | SILVER | SILVER | BLASTX | 823 | 824 | 100 | 98,3 | 824 | AAD11750.1 | Ag(+)-translocating P-type ATPase SilP |

| | | | | | | | | | | | | | | | | | | | | | | |
|---|---|---|---|---|---|---|---|---|---|---|---|---|---|---|---|---|---|---|---|---|---|---|
| 6322_chromosome | *Phytobacter diazotrophicus* | PD-PT1 | | silA | S13865_KC:i:1734711 | 12270 | 15413 | - | Cu(+)/Ag(+) efflux RND transport | plus | STRESS | METAL | COPPER/SILVER | COPPER/SILVER | BLASTX | 1048 | 1048 | 100 | 99,33 | 1048 | AAD11749.1 | Cu(+)/Ag(+) efflux RND transporter permease subunit SilA |
| 6322_chromosome | *Phytobacter diazotrophicus* | PD-PT1 | | silB | S13865_KC:i:1734711 | 15427 | 16716 | - | Cu(+)/Ag(+) efflux RND transport | plus | STRESS | METAL | COPPER/SILVER | COPPER/SILVER | BLASTX | 430 | 430 | 100 | 96,28 | 430 | AAD11748.1 | Cu(+)/Ag(+) efflux RND transporter periplasmic adaptor subunit Si |
| 6322_chromosome | *Phytobacter diazotrophicus* | PD-PT1 | | silF | S13865_KC:i:1734711 | 16833 | 17183 | - | Cu(+)/Ag(+) efflux RND transport | plus | STRESS | METAL | COPPER/SILVER | COPPER/SILVER | BLASTX | 117 | 117 | 100 | 96,58 | 117 | KGL71342.1 | Cu(+)/Ag(+) efflux RND transporter periplasmic metallochaperone |
| 6322_chromosome | *Phytobacter diazotrophicus* | PD-PT1 | | silC | S13865_KC:i:1734711 | 17216 | 18598 | - | Cu(+)/Ag(+) efflux RND transport | plus | STRESS | METAL | COPPER/SILVER | COPPER/SILVER | BLASTX | 461 | 461 | 100 | 96,96 | 461 | SPD-PT96884.1 | Cu(+)/Ag(+) efflux RND transporter outer membrane channel SilC |
| 6322_chromosome | *Phytobacter diazotrophicus* | PD-PT1 | | silR | S13865_KC:i:1734711 | 18788 | 19465 | + | copper/silver response regulator | plus | STRESS | METAL | COPPER/SILVER | COPPER/SILVER | BLASTX | 226 | 226 | 100 | 97,79 | 226 | SPD-PT96883.1 | copper/silver response regulator transcription factor SilR |
| 6322_chromosome | *Phytobacter diazotrophicus* | PD-PT1 | | silS | S13865_KC:i:1734711 | 19461 | 20930 | + | copper/silver sensor histidine kina | plus | STRESS | METAL | COPPER/SILVER | COPPER/SILVER | BLASTX | 490 | 491 | 99,8 | 98,78 | 490 | SPD-PT96882.1 | copper/silver sensor histidine kinase SilS |
| 6322_chromosome | *Phytobacter diazotrophicus* | PD-PT1 | | oqxA | S14556_KC:i:1035348 | 6306 | 7478 | + | multidrug efflux RND transporter | core | AMR | AMR | PHENICOL/QUINOLO | PHENICOL/QUINOL | BLASTX | 391 | 391 | 100 | 90,54 | 391 | WP_002914189. | multidrug efflux RND transporter periplasmic adaptor subunit Oqx |
| 6322_chromosome | *Phytobacter diazotrophicus* | PD-PT1 | | oqxB | S14556_KC:i:1035348 | 7505 | 10654 | + | multidrug efflux RND transporter | core | AMR | AMR | PHENICOL/QUINOLO | PHENICOL/QUINOL | BLASTX | 1050 | 1050 | 100 | 97,05 | 1050 | WP_004174783. | multidrug efflux RND transporter permease subunit OqxB5 |
| 6322_chromosome | *Phytobacter diazotrophicus* | PD-PT1 | | arsC | S15922_KC:i:5310449 | 41372 | 41794 | + | glutaredoxin-dependent arsenate | plus | STRESS | METAL | ARSENIC | ARSENATE | BLASTX | 141 | 141 | 100 | 92,2 | 141 | BAA24824.1 | glutaredoxin-dependent arsenate reductase |
| 6322_chromosome | *Phytobacter diazotrophicus* | PD-PT1 | | fieF | S16008_KC:i:12623816 | 63674 | 64549 | - | CDF family cation-efflux transpor | plus | STRESS | METAL | NA | NA | BLASTX | 292 | 300 | 97,33 | 88,36 | 292 | BAE77395.1 | CDF family cation-efflux transporter FieF |
| 6322_plasmid_1 | *Phytobacter diazotrophicus* | PD-PT1 | 1 | sul1 | S13201_KC:i:237677 | 28 | 864 | - | sulfonamide-resistant dihydropter | core | AMR | AMR | SULFONAMIDE | SULFONAMIDE | EXACTX | 279 | 279 | 100 | 100 | 279 | WP_000259031. | sulfonamide-resistant dihydropteroate synthase Sul1 |
| 6322_plasmid_1 | *Phytobacter diazotrophicus* | PD-PT1 | 1 | qacE | S13201_KC:i:237677 | 861 | 1133 | - | quaternary ammonium compound | core | STRESS | BIOCIDE | QUATERNARY AMM | QUATERNARY AMM | PARTIAL_CO | 91 | 115 | 79,13 | 100 | 91 | WP_000679427. | quaternary ammonium compound efflux SMR transporter QacE de |
| 6322_plasmid_1 | *Phytobacter diazotrophicus* | PD-PT1 | 1 | blaDHA-7 | S14203_KC:i:2288899 | 1384 | 2520 | + | extended-spectrum class C beta- | core | AMR | AMR | BETA-LACTAM | CEPHALOSPORIN | ALLELEX | 379 | 379 | 100 | 100 | 379 | WP_058648119. | extended-spectrum class C beta-lactamase DHA-7 |
| 6322_plasmid_1 | *Phytobacter diazotrophicus* | PD-PT1 | 1 | qnrB4 | S14203_KC:i:2288899 | 6647 | 7288 | + | quinolone resistance pentapeptid | core | AMR | AMR | QUINOLONE | QUINOLONE | ALLELEX | 214 | 214 | 100 | 100 | 214 | WP_017900990. | quinolone resistance pentapeptide repeat protein QnrB4 |
| 6322_plasmid_1 | *Phytobacter diazotrophicus* | PD-PT1 | 1 | merE | S14688_KC:i:3431705 | 4388 | 4621 | - | broad-spectrum mercury transpor | plus | STRESS | METAL | MERCURY | MERCURY | BLASTX | 78 | 78 | 100 | 96,15 | 78 | AAC38236.1 | broad-spectrum mercury transporter MerE |
| 6322_plasmid_1 | *Phytobacter diazotrophicus* | PD-PT1 | 1 | merD | S14688_KC:i:3431705 | 4621 | 4983 | - | mercury resistance co-regulator M | plus | STRESS | METAL | MERCURY | MERCURY | BLASTX | 121 | 121 | 100 | 90,08 | 121 | AAC38221.1 | mercury resistance co-regulator MerD |
| 6322_plasmid_1 | *Phytobacter diazotrophicus* | PD-PT1 | 1 | merA | S14688_KC:i:3431705 | 5004 | 6686 | - | mercury(II) reductase | plus | STRESS | METAL | MERCURY | MERCURY | BLASTX | 561 | 561 | 100 | 93,05 | 561 | ACU65296.1 | mercury(II) reductase |
| 6322_plasmid_1 | *Phytobacter diazotrophicus* | PD-PT1 | 1 | merT | S14688_KC:i:3431705 | 7472 | 7816 | - | mercuric transport protein MerT | plus | STRESS | METAL | MERCURY | MERCURY | BLASTX | 115 | 116 | 99,14 | 99,13 | 115 | CAA70196.1 | mercuric transport protein MerT |
| 6322_plasmid_1 | *Phytobacter diazotrophicus* | PD-PT1 | 1 | merR | S14688_KC:i:3431705 | 7906 | 8331 | + | mercury resistance transcriptiona | plus | STRESS | METAL | MERCURY | MERCURY | BLASTX | 142 | 144 | 98,61 | 92,96 | 142 | CAA77320.1 | mercury resistance transcriptional regulator MerR |
| 6322_plasmid_1 | *Phytobacter diazotrophicus* | PD-PT1 | 1 | blaTEM-1 | S14688_KC:i:3431705 | 14930 | 15787 | - | broad-spectrum class A beta-lacta | core | AMR | AMR | BETA-LACTAM | BETA-LACTAM | ALLELEX | 286 | 286 | 100 | 100 | 286 | WP_000027057. | broad-spectrum class A beta-lactamase TEM-1 |
| 6322_plasmid_1 | *Phytobacter diazotrophicus* | PD-PT1 | 1 | blaSHV-12 | S283756_KC:i:509190 | 150 | 1007 | + | extended-spectrum class A beta-l | core | AMR | AMR | BETA-LACTAM | CEFIDEROCOL/CEF | ALLELEX | 286 | 286 | 100 | 100 | 286 | WP_002904004. | extended-spectrum class A beta-lactamase SHV-12 |
| 6322_plasmid_1 | *Phytobacter diazotrophicus* | PD-PT1 | 1 | aac(6')-IIc | S288725_KC:i:1016419 | 1992 | 2570 | + | aminoglycoside N-acetyltransfera | core | AMR | AMR | AMINOGLYCOSIDE | GENTAMICIN/KANA | EXACTX | 193 | 193 | 100 | 100 | 193 | WP_012695484. | aminoglycoside N-acetyltransferase AAC(6')-IIc |
| 6322_plasmid_1 | *Phytobacter diazotrophicus* | PD-PT1 | 1 | aac(3)-IIg | S288725_KC:i:1016419 | 4658 | 5464 | + | aminoglycoside N-acetyltransfera | core | AMR | AMR | AMINOGLYCOSIDE | GENTAMICIN | EXACTX | 269 | 269 | 100 | 100 | 269 | WP_012695485. | aminoglycoside N-acetyltransferase AAC(3)-IIg |
| 6322_plasmid_1 | *Phytobacter diazotrophicus* | PD-PT1 | 1 | arr | S288725_KC:i:1016419 | 5595 | 6005 | + | NAD(+)--rifampin ADP-ribosyltran | core | AMR | AMR | RIFAMYCIN | RIFAMYCIN | EXACTX | 137 | 137 | 100 | 100 | 137 | WP_012695486. | NAD(+)--rifampin ADP-ribosyltransferase |
| 6322_plasmid_1 | *Phytobacter diazotrophicus* | PD-PT1 | 1 | ere(A) | S288725_KC:i:1016419 | 6889 | 7926 | + | EreA family erythromycin esteras | core | AMR | AMR | MACROLIDE | ERYTHROMYCIN | PARTIALX | 346 | 408 | 84,8 | 100 | 346 | WP_021566672. | EreA family erythromycin esterase |
| 635_chromosome | *Phytobacter ursingii* | Pu-PT4d | | fieF | contig_1 | 644185 | 645057 | + | CDF family cation-efflux transpor | plus | STRESS | METAL | NA | NA | BLASTX | 291 | 300 | 97 | 87,97 | 291 | BAB89353.1 | CDF family cation-efflux transporter FieF |
| 635_chromosome | *Phytobacter ursingii* | Pu-PT4d | | aph(3')-Ia | contig_1 | 1929330 | 1930142 | + | aminoglycoside O-phosphotransf | core | AMR | AMR | AMINOGLYCOSIDE | KANAMYCIN | EXACTX | 271 | 271 | 100 | 100 | 271 | WP_012695470. | aminoglycoside O-phosphotransferase APH(3')-Ia |
| 635_chromosome | *Phytobacter ursingii* | Pu-PT4d | | clpK | contig_1 | 1937862 | 1940648 | - | heat shock survival AAA family AT | plus | STRESS | HEAT | NA | NA | BLASTX | 929 | 949 | 97,89 | 99,25 | 929 | ASF80763.1 | heat shock survival AAA family ATPase ClpK |
| 635_chromosome | *Phytobacter ursingii* | Pu-PT4d | | hsp20 | contig_1 | 1940757 | 1941323 | - | small heat shock protein sHSP20 | plus | STRESS | HEAT | NA | NA | EXACTX | 189 | 189 | 100 | 100 | 189 | CDY80020.1 | small heat shock protein sHSP20 |
| 635_chromosome | *Phytobacter ursingii* | Pu-PT4d | | arsR | contig_1 | 3106737 | 3107087 | + | As(III)-sensing metalloregulatory | plus | STRESS | METAL | ARSENIC | ARSENIC | EXACTX | 117 | 117 | 100 | 100 | 117 | AAB09624.1 | As(III)-sensing metalloregulatory transcriptional repressor ArsR |
| 635_chromosome | *Phytobacter ursingii* | Pu-PT4d | | arsD | contig_1 | 3107138 | 3107497 | + | arsenite efflux transporter metallo | plus | STRESS | METAL | ARSENIC | ARSENITE | BLASTX | 120 | 120 | 100 | 98,33 | 120 | AAB09625.1 | arsenite efflux transporter metallochaperone ArsD |
| 635_chromosome | *Phytobacter ursingii* | Pu-PT4d | | arsA | contig_1 | 3107518 | 3109266 | + | arsenite efflux transporter ATPase | plus | STRESS | METAL | ARSENIC | ARSENITE | BLASTX | 583 | 583 | 100 | 99,14 | 583 | AAB09626.1 | arsenite efflux transporter ATPase subunit ArsA |
| 635_chromosome | *Phytobacter ursingii* | Pu-PT4d | | arsB | contig_1 | 3109318 | 3110604 | + | arsenite efflux transporter membr | plus | STRESS | METAL | ARSENIC | ARSENITE | BLASTX | 429 | 429 | 100 | 98,37 | 429 | BAA24823.1 | arsenite efflux transporter membrane subunit ArsB |
| 635_chromosome | *Phytobacter ursingii* | Pu-PT4d | | arsC | contig_1 | 3110620 | 3111042 | + | glutaredoxin-dependent arsenate | plus | STRESS | METAL | ARSENIC | ARSENATE | BLASTX | 141 | 141 | 100 | 99,29 | 141 | AAB09628.1 | glutaredoxin-dependent arsenate reductase |
| 635_chromosome | *Phytobacter ursingii* | Pu-PT4d | | aph(3')-Ia | contig_1 | 3410732 | 3411544 | - | aminoglycoside O-phosphotransf | core | AMR | AMR | AMINOGLYCOSIDE | KANAMYCIN | EXACTX | 271 | 271 | 100 | 100 | 271 | WP_012695470. | aminoglycoside O-phosphotransferase APH(3')-Ia |
| 635_chromosome | *Phytobacter ursingii* | Pu-PT4d | | arsC | contig_1 | 3503985 | 3504407 | - | glutaredoxin-dependent arsenate | plus | STRESS | METAL | ARSENIC | ARSENATE | BLASTX | 141 | 141 | 100 | 99,29 | 141 | AAB09628.1 | glutaredoxin-dependent arsenate reductase |
| 635_chromosome | *Phytobacter ursingii* | Pu-PT4d | | arsB | contig_1 | 3504423 | 3505709 | - | arsenite efflux transporter membr | plus | STRESS | METAL | ARSENIC | ARSENITE | BLASTX | 429 | 429 | 100 | 98,37 | 429 | BAA24823.1 | arsenite efflux transporter membrane subunit ArsB |
| 635_chromosome | *Phytobacter ursingii* | Pu-PT4d | | arsA | contig_1 | 3505761 | 3507509 | - | arsenite efflux transporter ATPase | plus | STRESS | METAL | ARSENIC | ARSENITE | BLASTX | 583 | 583 | 100 | 99,14 | 583 | AAB09626.1 | arsenite efflux transporter ATPase subunit ArsA |
| 635_chromosome | *Phytobacter ursingii* | Pu-PT4d | | arsD | contig_1 | 3507530 | 3507889 | - | arsenite efflux transporter metallo | plus | STRESS | METAL | ARSENIC | ARSENITE | BLASTX | 120 | 120 | 100 | 98,33 | 120 | AAB09625.1 | arsenite efflux transporter metallochaperone ArsD |
| 635_chromosome | *Phytobacter ursingii* | Pu-PT4d | | arsR | contig_1 | 3507940 | 3508290 | - | As(III)-sensing metalloregulatory | plus | STRESS | METAL | ARSENIC | ARSENIC | EXACTX | 117 | 117 | 100 | 100 | 117 | AAB09624.1 | As(III)-sensing metalloregulatory transcriptional repressor ArsR |
| 635_chromosome | *Phytobacter ursingii* | Pu-PT4d | | aph(3')-Ia | contig_1 | 3970287 | 3971099 | - | aminoglycoside O-phosphotransf | core | AMR | AMR | AMINOGLYCOSIDE | KANAMYCIN | EXACTX | 271 | 271 | 100 | 100 | 271 | WP_012695470. | aminoglycoside O-phosphotransferase APH(3')-Ia |
| 635_plasmid_AA739 | *Phytobacter ursingii* | Pu-PT4d | 48 | terW | contig_2 | 163883 | 164347 | - | tellurium resistance protein TerW | plus | STRESS | METAL | TELLURIUM | TELLURIUM | EXACTX | 155 | 155 | 100 | 100 | 155 | AAC44736.1 | tellurium resistance protein TerW |
| 635_plasmid_AA739 | *Phytobacter ursingii* | Pu-PT4d | 48 | terZ | contig_2 | 170918 | 171496 | + | tellurium resistance-associated p | plus | STRESS | METAL | TELLURIUM | TELLURIUM | EXACTX | 193 | 193 | 100 | 100 | 193 | AAA86846.1 | tellurium resistance-associated protein TerZ |
| 635_plasmid_AA739 | *Phytobacter ursingii* | Pu-PT4d | 48 | terD | contig_2 | 174247 | 174822 | + | tellurium resistance membrane pr | plus | STRESS | METAL | TELLURIUM | TELLURIUM | BLASTX | 192 | 192 | 100 | 95,31 | 192 | AAA98292.1 | tellurium resistance membrane protein TerD |
| 635_plasmid_AA739 | *Phytobacter ursingii* | Pu-PT4d | 48 | ant(2'')-Ia | contig_2 | 233960 | 234490 | + | aminoglycoside nucleotidyltransfe | core | AMR | AMR | AMINOGLYCOSIDE | GENTAMICIN/KANA | EXACTX | 177 | 177 | 100 | 100 | 177 | WP_000381802. | aminoglycoside nucleotidyltransferase ANT(2'')-Ia |
| 635_plasmid_AA739 | *Phytobacter ursingii* | Pu-PT4d | 48 | aadA2 | contig_2 | 234551 | 235339 | + | ANT(3'')-Ia family aminoglycoside | core | AMR | AMR | AMINOGLYCOSIDE | STREPTOMYCIN | EXACTX | 263 | 263 | 100 | 100 | 263 | WP_001261740. | ANT(3'')-Ia family aminoglycoside nucleotidyltransferase AadA2 |
| 635_plasmid_AA739 | *Phytobacter ursingii* | Pu-PT4d | 48 | qacEdelta1 | contig_2 | 235506 | 235850 | + | quaternary ammonium compound | core | STRESS | BIOCIDE | QUATERNARY AMM | QUATERNARY AMM | ALLELEX | 115 | 115 | 100 | 100 | 115 | WP_000679427. | quaternary ammonium compound efflux SMR transporter QacE de |
| 635_plasmid_AA739 | *Phytobacter ursingii* | Pu-PT4d | 48 | sul1 | contig_2 | 235847 | 236683 | + | sulfonamide-resistant dihydropter | core | AMR | AMR | SULFONAMIDE | SULFONAMIDE | EXACTX | 279 | 279 | 100 | 100 | 279 | WP_000259031. | sulfonamide-resistant dihydropteroate synthase Sul1 |
| 635_plasmid_AA739 | *Phytobacter ursingii* | Pu-PT4d | 48 | qnrA1 | contig_2 | 238896 | 239549 | + | quinolone resistance pentapeptid | core | AMR | AMR | QUINOLONE | QUINOLONE | ALLELEX | 218 | 218 | 100 | 100 | 218 | WP_012579084. | quinolone resistance pentapeptide repeat protein QnrA1 |
| 635_plasmid_AA739 | *Phytobacter ursingii* | Pu-PT4d | 48 | qacE | contig_2 | 240923 | 241207 | + | quaternary ammonium compound | core | STRESS | BIOCIDE | QUATERNARY AMM | QUATERNARY AMM | PARTIALX | 95 | 115 | 82,61 | 95,79 | 95 | WP_000679427. | quaternary ammonium compound efflux SMR transporter QacE de |
| 635_plasmid_AA739 | *Phytobacter ursingii* | Pu-PT4d | 48 | sul1 | contig_2 | 241204 | 242040 | + | sulfonamide-resistant dihydropter | core | AMR | AMR | SULFONAMIDE | SULFONAMIDE | BLASTX | 279 | 279 | 100 | 99,64 | 279 | WP_000259031. | sulfonamide-resistant dihydropteroate synthase Sul1 |
| 635_plasmid_AA739 | *Phytobacter ursingii* | Pu-PT4d | 48 | merR | contig_2 | 254291 | 254716 | - | mercury resistance transcriptiona | plus | STRESS | METAL | MERCURY | MERCURY | BLASTX | 142 | 144 | 98,61 | 92,96 | 142 | CAA77320.1 | mercury resistance transcriptional regulator MerR |
| 635_plasmid_AA739 | *Phytobacter ursingii* | Pu-PT4d | 48 | merT | contig_2 | 254806 | 255150 | + | mercuric transport protein MerT | plus | STRESS | METAL | MERCURY | MERCURY | BLASTX | 115 | 116 | 99,14 | 99,13 | 115 | CAA70196.1 | mercuric transport protein MerT |
| 635_plasmid_AA739 | *Phytobacter ursingii* | Pu-PT4d | 48 | merA | contig_2 | 255936 | 257618 | + | mercury(II) reductase | plus | STRESS | METAL | MERCURY | MERCURY | BLASTX | 561 | 561 | 100 | 93,23 | 561 | ACU65296.1 | mercury(II) reductase |
| 635_plasmid_AA739 | *Phytobacter ursingii* | Pu-PT4d | 48 | merD | contig_2 | 257639 | 258001 | + | mercury resistance co-regulator M | plus | STRESS | METAL | MERCURY | MERCURY | BLASTX | 121 | 121 | 100 | 90,08 | 121 | AAC38221.1 | mercury resistance co-regulator MerD |
| 635_plasmid_AA739 | *Phytobacter ursingii* | Pu-PT4d | 48 | merE | contig_2 | 258001 | 258234 | + | broad-spectrum mercury transpor | plus | STRESS | METAL | MERCURY | MERCURY | BLASTX | 78 | 78 | 100 | 96,15 | 78 | AAC38236.1 | broad-spectrum mercury transporter MerE |
| 635_plasmid_AA739 | *Phytobacter ursingii* | Pu-PT4d | 48 | arsC | contig_2 | 309528 | 309947 | - | glutaredoxin-dependent arsenate | plus | STRESS | METAL | ARSENIC | ARSENATE | BLASTX | 140 | 141 | 99,29 | 90 | 140 | AAA21096.1 | glutaredoxin-dependent arsenate reductase |
| 635_plasmid_AA739 | *Phytobacter ursingii* | Pu-PT4d | 48 | aph(3')-Ia | contig_2 | 318098 | 318910 | - | aminoglycoside O-phosphotransf | core | AMR | AMR | AMINOGLYCOSIDE | KANAMYCIN | EXACTX | 271 | 271 | 100 | 100 | 271 | WP_012695470. | aminoglycoside O-phosphotransferase APH(3')-Ia |
| 635_plasmid_AA831 | *Phytobacter ursingii* | Pu-PT4d | 9 | aph(3')-Ia | contig_3 | 80 | 622 | - | aminoglycoside O-phosphotransf | core | AMR | AMR | AMINOGLYCOSIDE | KANAMYCIN | PARTIALX | 181 | 271 | 67,16 | 97,25 | 182 | WP_012695470. | aminoglycoside O-phosphotransferase APH(3')-Ia |
| 635_plasmid_AA831 | *Phytobacter ursingii* | Pu-PT4d | 9 | pcoS | contig_3 | 5901 | 6611 | - | copper resistance membrane spa | plus | STRESS | METAL | COPPER | COPPER | PARTIALX | 237 | 466 | 50,86 | 97,05 | 237 | CAA58530.1 | copper resistance membrane spanning protein PcoS |
| 635_plasmid_AA831 | *Phytobacter ursingii* | Pu-PT4d | 9 | pcoD | contig_3 | 7340 | 8236 | - | copper resistance inner membran | plus | STRESS | METAL | COPPER | COPPER | BLASTX | 299 | 309 | 96,76 | 98,33 | 299 | CAA58528.1 | copper resistance inner membrane protein PcoD |
| 635_plasmid_AA831 | *Phytobacter ursingii* | Pu-PT4d | 9 | pcoC | contig_3 | 8275 | 8652 | - | copper resistance system metallo | plus | STRESS | METAL | COPPER | COPPER | EXACTX | 126 | 126 | 100 | 100 | 126 | CAA58527.1 | copper resistance system metallochaperone PcoC |
| 635_plasmid_AA831 | *Phytobacter ursingii* | Pu-PT4d | 9 | pcoB | contig_3 | 9044 | 9550 | - | copper-binding protein PcoB | plus | STRESS | METAL | COPPER | COPPER | PARTIALX | 169 | 296 | 57,09 | 99,41 | 169 | CAA58526.1 | copper-binding protein PcoB |
| 635_plasmid_AA831 | *Phytobacter ursingii* | Pu-PT4d | 9 | silA | contig_3 | 16682 | 19624 | - | Cu(+)/Ag(+) efflux RND transport | plus | STRESS | METAL | COPPER/SILVER | COPPER/SILVER | BLASTX | 981 | 1048 | 93,61 | 98,88 | 981 | AAD11749.1 | Cu(+)/Ag(+) efflux RND transporter permease subunit SilA |
| 635_plasmid_AA831 | *Phytobacter ursingii* | Pu-PT4d | 9 | silC | contig_3 | 21857 | 22807 | - | Cu(+)/Ag(+) efflux RND transport | plus | STRESS | METAL | COPPER/SILVER | COPPER/SILVER | PARTIALX | 317 | 461 | 68,76 | 96,85 | 317 | SPD-PT96884.1 | Cu(+)/Ag(+) efflux RND transporter outer membrane channel SilC |
| 635_plasmid_AA831 | *Phytobacter ursingii* | Pu-PT4d | 9 | silR | contig_3 | 22996 | 23673 | + | copper/silver response regulator | plus | STRESS | METAL | COPPER/SILVER | COPPER/SILVER | INTERNAL_S | 226 | 226 | 100 | 94,69 | 226 | SPD-PT96883.1 | copper/silver response regulator transcription factor SilR |
| 635_plasmid_AA831 | *Phytobacter ursingii* | Pu-PT4d | 9 | merR | contig_3 | 67994 | 68419 | - | mercury resistance transcriptiona | plus | STRESS | METAL | MERCURY | MERCURY | BLASTX | 142 | 144 | 98,61 | 92,96 | 142 | CAA77320.1 | mercury resistance transcriptional regulator MerR |
| 635_plasmid_AA831 | *Phytobacter ursingii* | Pu-PT4d | 9 | merT | contig_3 | 68509 | 68853 | + | mercuric transport protein MerT | plus | STRESS | METAL | MERCURY | MERCURY | BLASTX | 115 | 116 | 99,14 | 99,13 | 115 | CAA70196.1 | mercuric transport protein MerT |
| 635_plasmid_AA831 | *Phytobacter ursingii* | Pu-PT4d | 9 | merA | contig_3 | 69639 | 71321 | + | mercury(II) reductase | plus | STRESS | METAL | MERCURY | MERCURY | BLASTX | 561 | 561 | 100 | 93,23 | 561 | ACU65296.1 | mercury(II) reductase |
| 635_plasmid_AA831 | *Phytobacter ursingii* | Pu-PT4d | 9 | merD | contig_3 | 71342 | 71704 | + | mercury resistance co-regulator M | plus | STRESS | METAL | MERCURY | MERCURY | BLASTX | 121 | 121 | 100 | 90,08 | 121 | AAC38221.1 | mercury resistance co-regulator MerD |
| 635_plasmid_AA831 | *Phytobacter ursingii* | Pu-PT4d | 9 | merE | contig_3 | 71704 | 71937 | + | broad-spectrum mercury transpor | plus | STRESS | METAL | MERCURY | MERCURY | BLASTX | 78 | 78 | 100 | 96,15 | 78 | AAC38236.1 | broad-spectrum mercury transporter MerE |
| 635_plasmid_AA831 | *Phytobacter ursingii* | Pu-PT4d | 9 | arsR | contig_3 | 87910 | 88260 | + | As(III)-sensing metalloregulatory | plus | STRESS | METAL | ARSENIC | ARSENIC | EXACTX | 117 | 117 | 100 | 100 | 117 | AAB09624.1 | As(III)-sensing metalloregulatory transcriptional repressor ArsR |
| 635_plasmid_AA831 | *Phytobacter ursingii* | Pu-PT4d | 9 | arsD | contig_3 | 88311 | 88670 | + | arsenite efflux transporter metallo | plus | STRESS | METAL | ARSENIC | ARSENITE | BLASTX | 120 | 120 | 100 | 98,33 | 120 | AAB09625.1 | arsenite efflux transporter metallochaperone ArsD |
| 635_plasmid_AA831 | *Phytobacter ursingii* | Pu-PT4d | 9 | arsA | contig_3 | 88691 | 90439 | + | arsenite efflux transporter ATPase | plus | STRESS | METAL | ARSENIC | ARSENITE | BLASTX | 583 | 583 | 100 | 99,14 | 583 | AAB09626.1 | arsenite efflux transporter ATPase subunit ArsA |
| 635_plasmid_AA831 | *Phytobacter ursingii* | Pu-PT4d | 9 | arsB | contig_3 | 90491 | 91777 | + | arsenite efflux transporter membr | plus | STRESS | METAL | ARSENIC | ARSENITE | BLASTX | 429 | 429 | 100 | 98,37 | 429 | BAA24823.1 | arsenite efflux transporter membrane subunit ArsB |
| 635_plasmid_AA831 | *Phytobacter ursingii* | Pu-PT4d | 9 | arsC | contig_3 | 91793 | 92215 | + | glutaredoxin-dependent arsenate | plus | STRESS | METAL | ARSENIC | ARSENATE | BLASTX | 141 | 141 | 100 | 99,29 | 141 | AAB09628.1 | glutaredoxin-dependent arsenate reductase |
| 635_plasmid_AA831 | *Phytobacter ursingii* | Pu-PT4d | 9 | aph(3')-Ia | contig_3 | 128955 | 129767 | - | aminoglycoside O-phosphotransf | core | AMR | AMR | AMINOGLYCOSIDE | KANAMYCIN | EXACTX | 271 | 271 | 100 | 100 | 271 | WP_012695470. | aminoglycoside O-phosphotransferase APH(3')-Ia |
| 635_plasmid_AA831 | *Phytobacter ursingii* | Pu-PT4d | 9 | aph(3')-Ia | contig_3 | 137717 | 138529 | - | aminoglycoside O-phosphotransf | core | AMR | AMR | AMINOGLYCOSIDE | KANAMYCIN | EXACTX | 271 | 271 | 100 | 100 | 271 | WP_012695470. | aminoglycoside O-phosphotransferase APH(3')-Ia |
| 635_plasmid_AA831 | *Phytobacter ursingii* | Pu-PT4d | 9 | pcoS | contig_3 | 143161 | 144534 | - | copper resistance membrane spa | plus | STRESS | METAL | COPPER | COPPER | BLASTX | 458 | 466 | 98,28 | 98,69 | 458 | CAA58530.1 | copper resistance membrane spanning protein PcoS |
| 635_plasmid_AA831 | *Phytobacter ursingii* | Pu-PT4d | 9 | pcoR | contig_3 | 144534 | 145211 | - | copper response regulator transc | plus | STRESS | METAL | COPPER | COPPER | EXACTX | 226 | 226 | 100 | 100 | 226 | CAA58529.1 | copper response regulator transcription factor PcoR |
| 635_plasmid_AA831 | *Phytobacter ursingii* | Pu-PT4d | 9 | pcoD | contig_3 | 145269 | 146195 | - | copper resistance inner membran | plus | STRESS | METAL | COPPER | COPPER | EXACTX | 309 | 309 | 100 | 100 | 309 | CAA58528.1 | copper resistance inner membrane protein PcoD |
| 635_plasmid_AA831 | *Phytobacter ursingii* | Pu-PT4d | 9 | pcoC | contig_3 | 146203 | 146580 | - | copper resistance system metallo | plus | STRESS | METAL | COPPER | COPPER | EXACTX | 126 | 126 | 100 | 100 | 126 | CAA58527.1 | copper resistance system metallochaperone PcoC |
| 635_plasmid_AA831 | *Phytobacter ursingii* | Pu-PT4d | 9 | pcoB | contig_3 | 146623 | 147510 | - | copper-binding protein PcoB | plus | STRESS | METAL | COPPER | COPPER | BLASTX | 296 | 296 | 100 | 99,66 | 296 | CAA58526.1 | copper-binding protein PcoB |
| 635_plasmid_AA831 | *Phytobacter ursingii* | Pu-PT4d | 9 | pcoA | contig_3 | 147519 | 149333 | - | multicopper oxidase PcoA | plus | STRESS | METAL | COPPER | COPPER | EXACTX | 605 | 605 | 100 | 100 | 605 | CAA58525.1 | multicopper oxidase PcoA |
| 635_plasmid_AA831 | *Phytobacter ursingii* | Pu-PT4d | 9 | silP | contig_3 | 151318 | 153786 | - | Ag(+)-translocating P-type ATPas | plus | STRESS | METAL | SILVER | SILVER | BLASTX | 823 | 824 | 100 | 98,54 | 824 | AAD11750.1 | Ag(+)-translocating P-type ATPase SilP |
| 635_plasmid_AA831 | *Phytobacter ursingii* | Pu-PT4d | 9 | silA | contig_3 | 154414 | 157557 | - | Cu(+)/Ag(+) efflux RND transport | plus | STRESS | METAL | COPPER/SILVER | COPPER/SILVER | BLASTX | 1048 | 1048 | 100 | 99,14 | 1048 | AAD11749.1 | Cu(+)/Ag(+) efflux RND transporter permease subunit SilA |
| 635_plasmid_AA831 | *Phytobacter ursingii* | Pu-PT4d | 9 | silB | contig_3 | 157571 | 158860 | - | Cu(+)/Ag(+) efflux RND transport | plus | STRESS | METAL | COPPER/SILVER | COPPER/SILVER | BLASTX | 430 | 430 | 100 | 96,05 | 430 | AAD11748.1 | Cu(+)/Ag(+) efflux RND transporter periplasmic adaptor subunit Si |
| 635_plasmid_AA831 | *Phytobacter ursingii* | Pu-PT4d | 9 | silF | contig_3 | 158977 | 159327 | - | Cu(+)/Ag(+) efflux RND transport | plus | STRESS | METAL | COPPER/SILVER | COPPER/SILVER | BLASTX | 117 | 117 | 100 | 96,58 | 117 | KGL71342.1 | Cu(+)/Ag(+) efflux RND transporter periplasmic metallochaperone |
| 635_plasmid_AA831 | *Phytobacter ursingii* | Pu-PT4d | 9 | silC | contig_3 | 159360 | 160742 | - | Cu(+)/Ag(+) efflux RND transport | plus | STRESS | METAL | COPPER/SILVER | COPPER/SILVER | BLASTX | 461 | 461 | 100 | 96,96 | 461 | SPD-PT96884.1 | Cu(+)/Ag(+) efflux RND transporter outer membrane channel SilC |
| 635_plasmid_AA831 | *Phytobacter ursingii* | Pu-PT4d | 9 | silR | contig_3 | 160931 | 161608 | + | copper/silver response regulator | plus | STRESS | METAL | COPPER/SILVER | COPPER/SILVER | BLASTX | 226 | 226 | 100 | 97,79 | 226 | SPD-PT96883.1 | copper/silver response regulator transcription factor SilR |
| 635_plasmid_AA831 | *Phytobacter ursingii* | Pu-PT4d | 9 | silS | contig_3 | 161604 | 163058 | + | copper/silver sensor histidine kina | plus | STRESS | METAL | COPPER/SILVER | COPPER/SILVER | BLASTX | 485 | 491 | 98,78 | 98,14 | 485 | SPD-PT96882.1 | copper/silver sensor histidine kinase SilS |

| | | | | | | | | | | | | | | | | | | | | | | |
|---|---|---|---|---|---|---|---|---|---|---|---|---|---|---|---|---|---|---|---|---|---|---|
| 635_plasmid_AA831 | *Phytobacter ursingii* | Pu-PT4d | 9 | merR | contig_3 | 205931 | 206356 | - | mercury resistance transcriptiona | plus | STRESS | METAL | MERCURY | MERCURY | BLASTX | 142 | 144 | 98,61 | 92,96 | 142 | CAA77320.1 | mercury resistance transcriptional regulator MerR |
| 635_plasmid_AA831 | *Phytobacter ursingii* | Pu-PT4d | 9 | merT | contig_3 | 206446 | 206790 | + | mercuric transport protein MerT | plus | STRESS | METAL | MERCURY | MERCURY | BLASTX | 115 | 116 | 99,14 | 99,13 | 115 | CAA70196.1 | mercuric transport protein MerT |
| 635_plasmid_AA831 | *Phytobacter ursingii* | Pu-PT4d | 9 | merA | contig_3 | 207576 | 209258 | + | mercury(II) reductase | plus | STRESS | METAL | MERCURY | MERCURY | BLASTX | 561 | 561 | 100 | 93,23 | 561 | ACU65296.1 | mercury(II) reductase |
| 635_plasmid_AA831 | *Phytobacter ursingii* | Pu-PT4d | 9 | merE | contig_3 | 209384 | 209584 | + | broad-spectrum mercury transpo | plus | STRESS | METAL | MERCURY | MERCURY | PARTIAL_CO | 67 | 78 | 85,9 | 98,51 | 67 | AAC38236.1 | broad-spectrum mercury transporter MerE |
| 7270_chromosome | *Phytobacter diazotrophicus* | PD-PT1 | | oqxB | contig_1 | 345374 | 348523 | - | multidrug efflux RND transporter | core | AMR | AMR | PHENICOL/QUINOLO | PHENICOL/QUINOL | BLASTX | 1050 | 1050 | 100 | 97,05 | 1050 | WP_004174783. | multidrug efflux RND transporter permease subunit OqxB5 |
| 7270_chromosome | *Phytobacter diazotrophicus* | PD-PT1 | | oqxA | contig_1 | 348550 | 349722 | - | multidrug efflux RND transporter | core | AMR | AMR | PHENICOL/QUINOLO | PHENICOL/QUINOL | BLASTX | 391 | 391 | 100 | 90,54 | 391 | WP_002914189. | multidrug efflux RND transporter periplasmic adaptor subunit Oqx |
| 7270_chromosome | *Phytobacter diazotrophicus* | PD-PT1 | | arsC | contig_1 | 1081726 | 1082148 | - | glutaredoxin-dependent arsenate | plus | STRESS | METAL | ARSENIC | ARSENATE | BLASTX | 141 | 141 | 100 | 92,2 | 141 | BAA24824.1 | glutaredoxin-dependent arsenate reductase |
| 7270_chromosome | *Phytobacter diazotrophicus* | PD-PT1 | | pcoS | contig_1 | 1521604 | 1523001 | - | copper resistance membrane spa | plus | STRESS | METAL | COPPER | COPPER | BLASTX | 466 | 466 | 100 | 98,71 | 466 | CAA58530.1 | copper resistance membrane spanning protein PcoS |
| 7270_chromosome | *Phytobacter diazotrophicus* | PD-PT1 | | pcoR | contig_1 | 1523001 | 1523678 | - | copper response regulator transc | plus | STRESS | METAL | COPPER | COPPER | BLASTX | 226 | 226 | 100 | 99,56 | 226 | CAA58529.1 | copper response regulator transcription factor PcoR |
| 7270_chromosome | *Phytobacter diazotrophicus* | PD-PT1 | | pcoD | contig_1 | 1523736 | 1524662 | - | copper resistance inner membran | plus | STRESS | METAL | COPPER | COPPER | BLASTX | 309 | 309 | 100 | 99,68 | 309 | CAA58528.1 | copper resistance inner membrane protein PcoD |
| 7270_chromosome | *Phytobacter diazotrophicus* | PD-PT1 | | pcoC | contig_1 | 1524670 | 1525047 | - | copper resistance system metallo | plus | STRESS | METAL | COPPER | COPPER | EXACTX | 126 | 126 | 100 | 100 | 126 | CAA58527.1 | copper resistance system metallochaperone PcoC |
| 7270_chromosome | *Phytobacter diazotrophicus* | PD-PT1 | | pcoB | contig_1 | 1525090 | 1525977 | - | copper-binding protein PcoB | plus | STRESS | METAL | COPPER | COPPER | EXACTX | 296 | 296 | 100 | 100 | 296 | CAA58526.1 | copper-binding protein PcoB |
| 7270_chromosome | *Phytobacter diazotrophicus* | PD-PT1 | | pcoA | contig_1 | 1525986 | 1527800 | - | multicopper oxidase PcoA | plus | STRESS | METAL | COPPER | COPPER | EXACTX | 605 | 605 | 100 | 100 | 605 | CAA58525.1 | multicopper oxidase PcoA |
| 7270_chromosome | *Phytobacter diazotrophicus* | PD-PT1 | | silP | contig_1 | 1529785 | 1532253 | - | Ag(+)-translocating P-type ATPas | plus | STRESS | METAL | SILVER | SILVER | BLASTX | 823 | 824 | 100 | 98,3 | 824 | AAD11750.1 | Ag(+)-translocating P-type ATPase SilP |
| 7270_chromosome | *Phytobacter diazotrophicus* | PD-PT1 | | silA | contig_1 | 1532881 | 1536024 | - | Cu(+)/Ag(+) efflux RND transport | plus | STRESS | METAL | COPPER/SILVER | COPPER/SILVER | BLASTX | 1048 | 1048 | 100 | 99,33 | 1048 | AAD11749.1 | Cu(+)/Ag(+) efflux RND transporter permease subunit SilA |
| 7270_chromosome | *Phytobacter diazotrophicus* | PD-PT1 | | silB | contig_1 | 1536038 | 1537327 | - | Cu(+)/Ag(+) efflux RND transport | plus | STRESS | METAL | COPPER/SILVER | COPPER/SILVER | BLASTX | 430 | 430 | 100 | 96,28 | 430 | AAD11748.1 | Cu(+)/Ag(+) efflux RND transporter periplasmic adaptor subunit Si |
| 7270_chromosome | *Phytobacter diazotrophicus* | PD-PT1 | | silF | contig_1 | 1537444 | 1537794 | - | Cu(+)/Ag(+) efflux RND transport | plus | STRESS | METAL | COPPER/SILVER | COPPER/SILVER | BLASTX | 117 | 117 | 100 | 96,58 | 117 | KGL71342.1 | Cu(+)/Ag(+) efflux RND transporter periplasmic metallochaperone |
| 7270_chromosome | *Phytobacter diazotrophicus* | PD-PT1 | | silC | contig_1 | 1537827 | 1539209 | - | Cu(+)/Ag(+) efflux RND transport | plus | STRESS | METAL | COPPER/SILVER | COPPER/SILVER | BLASTX | 461 | 461 | 100 | 96,96 | 461 | SPD-PT96884.1 | Cu(+)/Ag(+) efflux RND transporter outer membrane channel SilC |
| 7270_chromosome | *Phytobacter diazotrophicus* | PD-PT1 | | silR | contig_1 | 1539399 | 1540076 | + | copper/silver response regulator | plus | STRESS | METAL | COPPER/SILVER | COPPER/SILVER | BLASTX | 226 | 226 | 100 | 97,79 | 226 | SPD-PT96883.1 | copper/silver response regulator transcription factor SilR |
| 7270_chromosome | *Phytobacter diazotrophicus* | PD-PT1 | | silS | contig_1 | 1540072 | 1541541 | + | copper/silver sensor histidine kina | plus | STRESS | METAL | COPPER/SILVER | COPPER/SILVER | BLASTX | 490 | 491 | 99,8 | 98,78 | 490 | SPD-PT96882.1 | copper/silver sensor histidine kinase SilS |
| 7270_chromosome | *Phytobacter diazotrophicus* | PD-PT1 | | fieF | contig_1 | 3710382 | 3711257 | + | CDF family cation-efflux transpor | plus | STRESS | METAL | NA | NA | BLASTX | 292 | 300 | 97,33 | 88,36 | 292 | BAE77395.1 | CDF family cation-efflux transporter FieF |
| 7270_plasmid_1 | *Phytobacter diazotrophicus* | PD-PT1 | 1 | blaTEM-1 | contig_2 | 17602 | 18459 | + | broad-spectrum class A beta-lacta | core | AMR | AMR | BETA-LACTAM | BETA-LACTAM | ALLELEX | 286 | 286 | 100 | 100 | 286 | WP_000027057. | broad-spectrum class A beta-lactamase TEM-1 |
| 7270_plasmid_1 | *Phytobacter diazotrophicus* | PD-PT1 | 1 | merR | contig_2 | 25058 | 25483 | - | mercury resistance transcriptiona | plus | STRESS | METAL | MERCURY | MERCURY | BLASTX | 142 | 144 | 98,61 | 92,96 | 142 | CAA77320.1 | mercury resistance transcriptional regulator MerR |
| 7270_plasmid_1 | *Phytobacter diazotrophicus* | PD-PT1 | 1 | merT | contig_2 | 25573 | 25917 | + | mercuric transport protein MerT | plus | STRESS | METAL | MERCURY | MERCURY | BLASTX | 115 | 116 | 99,14 | 99,13 | 115 | CAA70196.1 | mercuric transport protein MerT |
| 7270_plasmid_1 | *Phytobacter diazotrophicus* | PD-PT1 | 1 | merA | contig_2 | 26703 | 28385 | + | mercury(II) reductase | plus | STRESS | METAL | MERCURY | MERCURY | BLASTX | 561 | 561 | 100 | 93,05 | 561 | ACU65296.1 | mercury(II) reductase |
| 7270_plasmid_1 | *Phytobacter diazotrophicus* | PD-PT1 | 1 | merD | contig_2 | 28406 | 28768 | + | mercury resistance co-regulator M | plus | STRESS | METAL | MERCURY | MERCURY | BLASTX | 121 | 121 | 100 | 90,08 | 121 | AAC38221.1 | mercury resistance co-regulator MerD |
| 7270_plasmid_1 | *Phytobacter diazotrophicus* | PD-PT1 | 1 | merE | contig_2 | 28768 | 29001 | + | broad-spectrum mercury transpo | plus | STRESS | METAL | MERCURY | MERCURY | BLASTX | 78 | 78 | 100 | 96,15 | 78 | AAC38236.1 | broad-spectrum mercury transporter MerE |
| 7270_plasmid_1 | *Phytobacter diazotrophicus* | PD-PT1 | 1 | aac(6')-IIc | contig_2 | 41392 | 41970 | + | aminoglycoside N-acetyltransfera | core | AMR | AMR | AMINOGLYCOSIDE | GENTAMICIN/KANA | EXACTX | 193 | 193 | 100 | 100 | 193 | WP_012695484. | aminoglycoside N-acetyltransferase AAC(6')-IIc |
| 7270_plasmid_1 | *Phytobacter diazotrophicus* | PD-PT1 | 1 | aac(3)-IIg | contig_2 | 44058 | 44864 | + | aminoglycoside N-acetyltransfera | core | AMR | AMR | AMINOGLYCOSIDE | GENTAMICIN | EXACTX | 269 | 269 | 100 | 100 | 269 | WP_012695485. | aminoglycoside N-acetyltransferase AAC(3)-IIg |
| 7270_plasmid_1 | *Phytobacter diazotrophicus* | PD-PT1 | 1 | arr | contig_2 | 44995 | 45405 | + | NAD(+)--rifampin ADP-ribosyltran | core | AMR | AMR | RIFAMYCIN | RIFAMYCIN | EXACTX | 137 | 137 | 100 | 100 | 137 | WP_012695486. | NAD(+)--rifampin ADP-ribosyltransferase |
| 7270_plasmid_1 | *Phytobacter diazotrophicus* | PD-PT1 | 1 | ere(A) | contig_2 | 46289 | 47326 | + | EreA family erythromycin esteras | core | AMR | AMR | MACROLIDE | ERYTHROMYCIN | PARTIALX | 346 | 408 | 84,8 | 100 | 346 | WP_021566672. | EreA family erythromycin esterase |
| 7270_plasmid_1 | *Phytobacter diazotrophicus* | PD-PT1 | 1 | qacEdelta1 | contig_2 | 47512 | 47856 | + | quaternary ammonium compound | core | STRESS | BIOCIDE | QUATERNARY AMM | QUATERNARY AMM | ALLELEX | 115 | 115 | 100 | 100 | 115 | WP_000679427. | quaternary ammonium compound efflux SMR transporter QacE de |
| 7270_plasmid_1 | *Phytobacter diazotrophicus* | PD-PT1 | 1 | sul1 | contig_2 | 47853 | 48689 | + | sulfonamide-resistant dihydropter | core | AMR | AMR | SULFONAMIDE | SULFONAMIDE | EXACTX | 279 | 279 | 100 | 100 | 279 | WP_000259031. | sulfonamide-resistant dihydropteroate synthase Sul1 |
| 7270_plasmid_1 | *Phytobacter diazotrophicus* | PD-PT1 | 1 | qnrB4 | contig_2 | 57413 | 58054 | - | quinolone resistance pentapeptid | core | AMR | AMR | QUINOLONE | QUINOLONE | ALLELEX | 214 | 214 | 100 | 100 | 214 | WP_017900990. | quinolone resistance pentapeptide repeat protein QnrB4 |
| 7270_plasmid_1 | *Phytobacter diazotrophicus* | PD-PT1 | 1 | blaDHA-7 | contig_2 | 62181 | 63317 | - | extended-spectrum class C beta- | core | AMR | AMR | BETA-LACTAM | CEPHALOSPORIN | ALLELEX | 379 | 379 | 100 | 100 | 379 | WP_058648119. | extended-spectrum class C beta-lactamase DHA-7 |
| 7270_plasmid_1 | *Phytobacter diazotrophicus* | PD-PT1 | 1 | qacE | contig_2 | 64613 | 64897 | + | quaternary ammonium compound | core | STRESS | BIOCIDE | QUATERNARY AMM | QUATERNARY AMM | PARTIALX | 95 | 115 | 82,61 | 95,79 | 95 | WP_000679427. | quaternary ammonium compound efflux SMR transporter QacE de |
| 7270_plasmid_1 | *Phytobacter diazotrophicus* | PD-PT1 | 1 | sul1 | contig_2 | 64894 | 65730 | + | sulfonamide-resistant dihydropter | core | AMR | AMR | SULFONAMIDE | SULFONAMIDE | EXACTX | 279 | 279 | 100 | 100 | 279 | WP_000259031. | sulfonamide-resistant dihydropteroate synthase Sul1 |
| 7270_plasmid_1 | *Phytobacter diazotrophicus* | PD-PT1 | 1 | blaSHV-12 | contig_2 | 70724 | 71581 | - | extended-spectrum class A beta-l | core | AMR | AMR | BETA-LACTAM | CEFIDEROCOL/CEF | ALLELEX | 286 | 286 | 100 | 100 | 286 | WP_002904004. | extended-spectrum class A beta-lactamase SHV-12 |
| 835_chromosome | *Phytobacter diazotrophicus* | PD-PT1 | | silS | S59910_KC:i:2319123 | 5103 | 6572 | - | copper/silver sensor histidine kina | plus | STRESS | METAL | COPPER/SILVER | COPPER/SILVER | BLASTX | 490 | 491 | 99,8 | 98,78 | 490 | SPD-PT96882.1 | copper/silver sensor histidine kinase SilS |
| 835_chromosome | *Phytobacter diazotrophicus* | PD-PT1 | | silR | S59910_KC:i:2319123 | 6568 | 7245 | - | copper/silver response regulator | plus | STRESS | METAL | COPPER/SILVER | COPPER/SILVER | BLASTX | 226 | 226 | 100 | 97,79 | 226 | SPD-PT96883.1 | copper/silver response regulator transcription factor SilR |
| 835_chromosome | *Phytobacter diazotrophicus* | PD-PT1 | | silC | S59910_KC:i:2319123 | 7435 | 8817 | + | Cu(+)/Ag(+) efflux RND transport | plus | STRESS | METAL | COPPER/SILVER | COPPER/SILVER | BLASTX | 461 | 461 | 100 | 96,96 | 461 | SPD-PT96884.1 | Cu(+)/Ag(+) efflux RND transporter outer membrane channel SilC |
| 835_chromosome | *Phytobacter diazotrophicus* | PD-PT1 | | silF | S59910_KC:i:2319123 | 8850 | 9200 | + | Cu(+)/Ag(+) efflux RND transport | plus | STRESS | METAL | COPPER/SILVER | COPPER/SILVER | BLASTX | 117 | 117 | 100 | 96,58 | 117 | KGL71342.1 | Cu(+)/Ag(+) efflux RND transporter periplasmic metallochaperone |
| 835_chromosome | *Phytobacter diazotrophicus* | PD-PT1 | | silB | S59910_KC:i:2319123 | 9317 | 10606 | + | Cu(+)/Ag(+) efflux RND transport | plus | STRESS | METAL | COPPER/SILVER | COPPER/SILVER | BLASTX | 430 | 430 | 100 | 96,28 | 430 | AAD11748.1 | Cu(+)/Ag(+) efflux RND transporter periplasmic adaptor subunit Si |
| 835_chromosome | *Phytobacter diazotrophicus* | PD-PT1 | | silA | S59910_KC:i:2319123 | 10620 | 13763 | + | Cu(+)/Ag(+) efflux RND transport | plus | STRESS | METAL | COPPER/SILVER | COPPER/SILVER | BLASTX | 1048 | 1048 | 100 | 99,33 | 1048 | AAD11749.1 | Cu(+)/Ag(+) efflux RND transporter permease subunit SilA |
| 835_chromosome | *Phytobacter diazotrophicus* | PD-PT1 | | silP | S59910_KC:i:2319123 | 14391 | 16859 | + | Ag(+)-translocating P-type ATPas | plus | STRESS | METAL | SILVER | SILVER | BLASTX | 823 | 824 | 100 | 98,3 | 824 | AAD11750.1 | Ag(+)-translocating P-type ATPase SilP |
| 835_chromosome | *Phytobacter diazotrophicus* | PD-PT1 | | pcoA | S59910_KC:i:2319123 | 18844 | 20658 | + | multicopper oxidase PcoA | plus | STRESS | METAL | COPPER | COPPER | EXACTX | 605 | 605 | 100 | 100 | 605 | CAA58525.1 | multicopper oxidase PcoA |
| 835_chromosome | *Phytobacter diazotrophicus* | PD-PT1 | | pcoB | S59910_KC:i:2319123 | 20667 | 21554 | + | copper-binding protein PcoB | plus | STRESS | METAL | COPPER | COPPER | EXACTX | 296 | 296 | 100 | 100 | 296 | CAA58526.1 | copper-binding protein PcoB |
| 835_chromosome | *Phytobacter diazotrophicus* | PD-PT1 | | pcoC | S59910_KC:i:2319123 | 21597 | 21974 | + | copper resistance system metallo | plus | STRESS | METAL | COPPER | COPPER | EXACTX | 126 | 126 | 100 | 100 | 126 | CAA58527.1 | copper resistance system metallochaperone PcoC |
| 835_chromosome | *Phytobacter diazotrophicus* | PD-PT1 | | pcoD | S59910_KC:i:2319123 | 21982 | 22908 | + | copper resistance inner membran | plus | STRESS | METAL | COPPER | COPPER | BLASTX | 309 | 309 | 100 | 99,68 | 309 | CAA58528.1 | copper resistance inner membrane protein PcoD |
| 835_chromosome | *Phytobacter diazotrophicus* | PD-PT1 | | pcoR | S59910_KC:i:2319123 | 22966 | 23643 | + | copper response regulator transc | plus | STRESS | METAL | COPPER | COPPER | BLASTX | 226 | 226 | 100 | 99,56 | 226 | CAA58529.1 | copper response regulator transcription factor PcoR |
| 835_chromosome | *Phytobacter diazotrophicus* | PD-PT1 | | pcoS | S59910_KC:i:2319123 | 23643 | 25040 | + | copper resistance membrane spa | plus | STRESS | METAL | COPPER | COPPER | BLASTX | 466 | 466 | 100 | 98,71 | 466 | CAA58530.1 | copper resistance membrane spanning protein PcoS |
| 835_chromosome | *Phytobacter diazotrophicus* | PD-PT1 | | arsC | S63890_KC:i:7206146 | 36873 | 37295 | - | glutaredoxin-dependent arsenate | plus | STRESS | METAL | ARSENIC | ARSENATE | BLASTX | 141 | 141 | 100 | 92,2 | 141 | BAA24824.1 | glutaredoxin-dependent arsenate reductase |
| 835_chromosome | *Phytobacter diazotrophicus* | PD-PT1 | | fieF | S63898_KC:i:14535094 | 61242 | 62117 | + | CDF family cation-efflux transpor | plus | STRESS | METAL | NA | NA | BLASTX | 292 | 300 | 97,33 | 88,36 | 292 | BAE77395.1 | CDF family cation-efflux transporter FieF |
| 835_chromosome | *Phytobacter diazotrophicus* | PD-PT1 | | oqxB | S64656_KC:i:1364378 | 3691 | 6840 | - | multidrug efflux RND transporter | core | AMR | AMR | PHENICOL/QUINOLO | PHENICOL/QUINOL | BLASTX | 1050 | 1050 | 100 | 97,05 | 1050 | WP_004174783. | multidrug efflux RND transporter permease subunit OqxB5 |
| 835_chromosome | *Phytobacter diazotrophicus* | PD-PT1 | | oqxA | S64656_KC:i:1364378 | 6867 | 8039 | - | multidrug efflux RND transporter | core | AMR | AMR | PHENICOL/QUINOLO | PHENICOL/QUINOL | BLASTX | 391 | 391 | 100 | 90,54 | 391 | WP_002914189. | multidrug efflux RND transporter periplasmic adaptor subunit Oqx |
| 835_plasmid_0 | *Phytobacter diazotrophicus* | PD-PT1 | 1 | aac(6')-IIc | S30790_KC:i:1178130 | 1992 | 2570 | + | aminoglycoside N-acetyltransfera | core | AMR | AMR | AMINOGLYCOSIDE | GENTAMICIN/KANA | EXACTX | 193 | 193 | 100 | 100 | 193 | WP_012695484. | aminoglycoside N-acetyltransferase AAC(6')-IIc |
| 835_plasmid_0 | *Phytobacter diazotrophicus* | PD-PT1 | 1 | aac(3)-IIg | S30790_KC:i:1178130 | 4658 | 5464 | + | aminoglycoside N-acetyltransfera | core | AMR | AMR | AMINOGLYCOSIDE | GENTAMICIN | EXACTX | 269 | 269 | 100 | 100 | 269 | WP_012695485. | aminoglycoside N-acetyltransferase AAC(3)-IIg |
| 835_plasmid_0 | *Phytobacter diazotrophicus* | PD-PT1 | 1 | arr | S30790_KC:i:1178130 | 5595 | 6005 | + | NAD(+)--rifampin ADP-ribosyltran | core | AMR | AMR | RIFAMYCIN | RIFAMYCIN | EXACTX | 137 | 137 | 100 | 100 | 137 | WP_012695486. | NAD(+)--rifampin ADP-ribosyltransferase |
| 835_plasmid_0 | *Phytobacter diazotrophicus* | PD-PT1 | 1 | ere(A) | S30790_KC:i:1178130 | 6889 | 7926 | + | EreA family erythromycin esteras | core | AMR | AMR | MACROLIDE | ERYTHROMYCIN | PARTIALX | 346 | 408 | 84,8 | 100 | 346 | WP_021566672. | EreA family erythromycin esterase |
| 835_plasmid_0 | *Phytobacter diazotrophicus* | PD-PT1 | 1 | blaSHV-12 | S362777_KC:i:583729 | 3607 | 4464 | - | extended-spectrum class A beta-l | core | AMR | AMR | BETA-LACTAM | CEFIDEROCOL/CEF | ALLELEX | 286 | 286 | 100 | 100 | 286 | WP_002904004. | extended-spectrum class A beta-lactamase SHV-12 |
| 835_plasmid_0 | *Phytobacter diazotrophicus* | PD-PT1 | 1 | qnrB4 | S59494_KC:i:2692759 | 8774 | 9415 | - | quinolone resistance pentapeptid | core | AMR | AMR | QUINOLONE | QUINOLONE | ALLELEX | 214 | 214 | 100 | 100 | 214 | WP_017900990. | quinolone resistance pentapeptide repeat protein QnrB4 |
| 835_plasmid_0 | *Phytobacter diazotrophicus* | PD-PT1 | 1 | blaDHA-7 | S59494_KC:i:2692759 | 13542 | 14678 | - | extended-spectrum class C beta- | core | AMR | AMR | BETA-LACTAM | CEPHALOSPORIN | ALLELEX | 379 | 379 | 100 | 100 | 379 | WP_058648119. | extended-spectrum class C beta-lactamase DHA-7 |
| 835_plasmid_0 | *Phytobacter diazotrophicus* | PD-PT1 | 1 | sul1 | S59836_KC:i:280940 | 28 | 864 | - | sulfonamide-resistant dihydropter | core | AMR | AMR | SULFONAMIDE | SULFONAMIDE | EXACTX | 279 | 279 | 100 | 100 | 279 | WP_000259031. | sulfonamide-resistant dihydropteroate synthase Sul1 |
| 835_plasmid_0 | *Phytobacter diazotrophicus* | PD-PT1 | 1 | qacE | S59836_KC:i:280940 | 861 | 1133 | - | quaternary ammonium compound | core | STRESS | BIOCIDE | QUATERNARY AMM | QUATERNARY AMM | PARTIAL_CO | 91 | 115 | 79,13 | 100 | 91 | WP_000679427. | quaternary ammonium compound efflux SMR transporter QacE de |
| 835_plasmid_0 | *Phytobacter diazotrophicus* | PD-PT1 | 1 | blaTEM-1 | S63922_KC:i:3958834 | 7948 | 8805 | + | broad-spectrum class A beta-lacta | core | AMR | AMR | BETA-LACTAM | BETA-LACTAM | ALLELEX | 286 | 286 | 100 | 100 | 286 | WP_000027057. | broad-spectrum class A beta-lactamase TEM-1 |
| 835_plasmid_0 | *Phytobacter diazotrophicus* | PD-PT1 | 1 | merR | S63922_KC:i:3958834 | 15404 | 15829 | - | mercury resistance transcriptiona | plus | STRESS | METAL | MERCURY | MERCURY | BLASTX | 142 | 144 | 98,61 | 92,96 | 142 | CAA77320.1 | mercury resistance transcriptional regulator MerR |
| 835_plasmid_0 | *Phytobacter diazotrophicus* | PD-PT1 | 1 | merT | S63922_KC:i:3958834 | 15919 | 16263 | + | mercuric transport protein MerT | plus | STRESS | METAL | MERCURY | MERCURY | BLASTX | 115 | 116 | 99,14 | 99,13 | 115 | CAA70196.1 | mercuric transport protein MerT |
| 835_plasmid_0 | *Phytobacter diazotrophicus* | PD-PT1 | 1 | merA | S63922_KC:i:3958834 | 17049 | 18731 | + | mercury(II) reductase | plus | STRESS | METAL | MERCURY | MERCURY | BLASTX | 561 | 561 | 100 | 93,05 | 561 | ACU65296.1 | mercury(II) reductase |
| 835_plasmid_0 | *Phytobacter diazotrophicus* | PD-PT1 | 1 | merD | S63922_KC:i:3958834 | 18752 | 19114 | + | mercury resistance co-regulator M | plus | STRESS | METAL | MERCURY | MERCURY | BLASTX | 121 | 121 | 100 | 90,08 | 121 | AAC38221.1 | mercury resistance co-regulator MerD |
| 835_plasmid_0 | *Phytobacter diazotrophicus* | PD-PT1 | 1 | merE | S63922_KC:i:3958834 | 19114 | 19347 | + | broad-spectrum mercury transpo | plus | STRESS | METAL | MERCURY | MERCURY | BLASTX | 78 | 78 | 100 | 96,15 | 78 | AAC38236.1 | broad-spectrum mercury transporter MerE |

**Supplementary Table 4. Plasmidome of the Hospital environment *Phytobacter* isolates identified using MOB-suite.**

| Sequence_ID | Species | PT | PG | Size | rep_type | relaxase_type | PTU | MRG | ARG | num_contigs | gc | md5 | rep_type_accession | relaxase_type_accessi | mpf_type | mpf_type_accession | orit_type | orit_accession |
|---|---|---|---|---|---|---|---|---|---|---|---|---|---|---|---|---|---|---|
| 10218_plasmid_0 | *Phytobacter ursingii* | Pu-PT4e | 18 | 110582 | IncHI1B | - | - | YES | YES | 20 | 0,5256280407 | 2e8a0130b114ae66a4f1a63cab7878f1 | JN420336 | - | - | - | - | - |
| 10218_plasmid_1 | *Phytobacter ursingii* | Pu-PT4e | 13 | 202961 | IncFIB,IncFII,rep_cluster_2183,rep_cluster_2283 | MOBF | - | YES | NO | 22 | 0,4937056873 | d5439d56e2b11e9fc87e85e0a5f95e8c | CP024497_00001,AJ851089,CP0334 | NC_021501_00073 | MPF_F | NC_021501_00097,NC_006323_000 | - | - |
| 10280_plasmid_0 | *Phytobacter diazotrophicus* | Pd-PT1 | 6 | 35159 | - | - | - | NO | NO | 8 | 0,5115617623 | a5879a40f018d23d1b3a122e844c4f7d | - | - | - | - | - | - |
| 10280_plasmid_1 | *Phytobacter diazotrophicus* | Pd-PT1 | 8 | 22699 | - | - | - | NO | NO | 6 | 0,5252654302 | dc94b24618849ff660551265e128b089 | - | - | - | - | - | - |
| 10280_plasmid_2 | *Phytobacter diazotrophicus* | Pd-PT1 | 1 | 112798 | IncFII,rep_cluster_2203 | MOBF | PTU-E61 | YES | YES | 14 | 0,5378109541 | 7aec8cd6f5fce24609217da2b8215f21 | AJ851089,CP017588_00047 | CP011600_00015 | - | - | - | - |
| 10280_plasmid_3 | *Phytobacter diazotrophicus* | Pd-PT1 | 3 | 2572 | rep_cluster_2335 | - | - | NO | NO | 1 | 0,5143856921 | 20a11cfa70b9fb49098fda9078f2c263 | KU302809_00001 | - | - | - | MOB_unknow | NC_017722 |
| 10282_plasmid_0 | *Phytobacter diazotrophicus* | Pd-PT1 | 1 | 121659 | IncFII,rep_cluster_2203 | MOBF | - | YES | YES | 21 | 0,5381599388 | 4d043227ab3f9b9ea741f921c4537bc9 | AJ851089,CP017588_00047 | CP011600_00015 | - | - | - | - |
| 10282_plasmid_1 | *Phytobacter diazotrophicus* | Pd-PT1 | 14 | 14409 | - | - | - | NO | NO | 4 | 0,5140537164 | e263d6ee2149bc29ad7696a7a90fbd7b | - | - | - | - | - | - |
| 10282_plasmid_2 | *Phytobacter diazotrophicus* | Pd-PT1 | 15 | 17005 | - | - | - | NO | NO | 3 | 0,5256101147 | 9bf0745dc567e37dd6b3ff7e9f9dd661 | - | - | - | - | - | - |
| 10282_plasmid_3 | *Phytobacter diazotrophicus* | Pd-PT1 | 3 | 2572 | rep_cluster_2335 | - | PTU-E63 | NO | NO | 1 | 0,5213841369 | 284da0b2eec1d99c731cefe52886e6a8 | KU302809_00001 | - | - | - | MOB_unknow | NC_017722 |
| 10295_plasmid_0 | *Phytobacter diazotrophicus* | Pd-PT1 | 1 | 120610 | IncFII,rep_cluster_2203 | MOBF | - | YES | YES | 20 | 0,5382223696 | d63a37baced825e73bbe6e388cc7b723 | AJ851089,CP017588_00047 | CP011600_00015 | - | - | - | - |
| 10295_plasmid_1 | *Phytobacter diazotrophicus* | Pd-PT1 | 6 | 35136 | - | - | - | NO | NO | 8 | 0,5114412568 | 052bf1a8ef2cfcfa6084697bdb6ad620 | - | - | - | - | - | - |
| 10295_plasmid_2 | *Phytobacter diazotrophicus* | Pd-PT1 | 3 | 2572 | rep_cluster_2335 | - | - | NO | NO | 1 | 0,5124416796 | af8eb61e6512f61abaf6fcce2492c3a5 | KU302809_00001 | - | - | - | MOB_unknow | NC_017722 |
| 10426_pilon_plasmid_AA046 | *Phytobacter ursingii* | Pu-PT4e | 10 | 96143 | IncFII,rep_cluster_2183 | MOBF | CPTU-33115_1 | NO | NO | 1 | 0,5166158743 | 33c1163f134ce397fab3948263d87da1 | 000129__CP018340,CP033468_0000 | NC_021501_00073 | MPF_F | NC_021501_00097,NC_006323_000 | - | - |
| 10426_plasmid_2 | *Phytobacter ursingii* | Pu-PT4e | 11 | 187369 | IncFIB,IncFIB,rep_cluster_2283 | - | - | YES | YES | 1 | 0,5041709141 | 95020818a920283ff34249822d892ed6 | JN420336,CP024497_00001,CP0261 | - | MPF_F | NC_021492_00108 | - | - |
| 10466_plasmid_0 | *Phytobacter ursingii* | Pu-PT4e | 13 | 158018 | IncFII,rep_cluster_2183,rep_cluster_2283 | MOBF | - | YES | NO | 18 | 0,5114164209 | 918194bc9ff1aa07f4f7c2135e101a0f | AJ851089,CP033468_00001,CP0261 | NC_021501_00073 | MPF_F | NC_021501_00097,NC_006323_000 | - | - |
| 10466_plasmid_1 | *Phytobacter ursingii* | Pu-PT4e | 11 | 147831 | IncFIB,IncHI1B | - | - | YES | YES | 21 | 0,495992045 | 9acf6011f1cd3a73fdda6e12d3520b37 | CP024497_00001,JN420336 | - | MPF_F | NC_021492_00108 | - | - |
| 11020_pilon_plasmid_AC288 | *Phytobacter diazotrophicus* | Pd-PT1 | 19 | 16810 | - | - | PTU-E61 | NO | YES | 1 | 0,5165972635 | 0314fdf1b38f2acbf242b9dde66949cb | - | - | - | - | - | - |
| 11020_plasmid_1 | *Phytobacter diazotrophicus* | Pd-PT1 | 1 | 153259 | IncFII,rep_cluster_2203 | MOBF | PTU-E61 | YES | YES | 1 | 0,5353943325 | ecf1f6d1eb0c7dbb7462fc7cd94406ab | AJ851089,CP017588_00047 | CP011600_00015 | - | - | - | - |
| 11020_plasmid_3 | *Phytobacter diazotrophicus* | Pd-PT1 | 20 | 15598 | - | - | - | NO | NO | 1 | 0,514809591 | 8e82c8bc5c414f0446bbed27de359384 | - | - | - | - | - | - |
| 1166_plasmid_1 | *Phytobacter diazotrophicus* | Pd-PT1 | 1 | 150975 | IncFII,rep_cluster_2203 | MOBF | - | YES | YES | 1 | 0,5362874648 | 32f8405293063aeb588e74868df5dd37 | AJ851089,CP017588_00047 | CP011600_00015 | - | - | - | - |
| 1166_plasmid_2 | *Phytobacter diazotrophicus* | Pd-PT1 | 21 | 91676 | - | - | - | NO | NO | 1 | 0,5053994502 | 4d6ed2c6b57d6e996987f0d14dbe63ef | - | - | - | - | - | - |
| 1166_plasmid_3 | *Phytobacter diazotrophicus* | Pd-PT1 | 22 | 45877 | - | - | - | NO | NO | 1 | 0,5002942651 | 867d2a1bd542684622bc1347b4740c47 | - | - | - | - | - | - |
| 1166_plasmid_4 | *Phytobacter diazotrophicus* | Pd-PT1 | 23 | 45711 | - | - | - | NO | NO | 1 | 0,5101835444 | cd69fb1d04a1c42f7d441ded7c2e0319 | - | - | - | - | - | - |
| 12383_plasmid_1 | *Phytobacter diazotrophicus* | Pd-PT1 | 1 | 107331 | IncFII,rep_cluster_2203 | MOBF | - | YES | YES | 1 | 0,534682431 | 006f93634b0b21a2a2a21136862e5907 | AJ851089,CP017588_00047 | CP011600_00015 | - | - | - | - |
| 12388_plasmid_0 | *Phytobacter diazotrophicus* | Pd-PT1 | 1 | 120603 | IncFII,rep_cluster_2203 | MOBF | - | YES | YES | 20 | 0,5382370256 | 3623c17c65ee7b493da435b180b8de98 | AJ851089,CP017588_00047 | CP011600_00015 | - | - | - | - |
| 12388_plasmid_1 | *Phytobacter diazotrophicus* | Pd-PT1 | 6 | 37777 | - | - | - | NO | NO | 9 | 0,5054927601 | b44b32be05fcd4f1e40a97d78ee05d7c | - | - | - | - | - | - |
| 12388_plasmid_2 | *Phytobacter diazotrophicus* | Pd-PT1 | 3 | 2572 | rep_cluster_2335 | - | - | NO | NO | 1 | 0,5171073095 | 36f769eba76425ba7b8d68db9961e69c | KU302809_00001 | - | - | - | MOB_unknow | NC_017722 |
| 13643_plasmid_1 | *Phytobacter diazotrophicus* | Pd-PT1 | 1 | 137043 | IncFII,rep_cluster_2203 | MOBF | - | YES | YES | 1 | 0,5375174215 | 35daf8b30a552360616e76388ceebc43 | AJ851089,CP017588_00047 | CP011600_00015 | - | - | - | - |
| 14244_plasmid_AA002 | *Phytobacter ursingii* | Pu-PT4i | 24 | 73738 | IncL/M | MOBP | PTU-L/M | NO | YES | 1 | 0,5136022132 | 8d7f8844b6ded321317b7e977532e335 | JN626286 | NC_004464_00056 | MPF_I | NC_004464_00105,NC_005246_000 | - | - |
| 14244_plasmid_AA046 | *Phytobacter ursingii* | Pu-PT4i | 10 | 96138 | IncFII,rep_cluster_2183 | MOBF | CPTU-33115_1 | NO | NO | 1 | 0,5165907342 | 7a32cf74ef4a4cb3f4903d80fbbe6618 | 000129__CP018340,CP033468_0000 | NC_021501_00073 | MPF_F | NC_021501_00097,NC_006323_000 | - | - |
| 14244_plasmid_AA831 | *Phytobacter ursingii* | Pu-PT4i | 43 | 122838 | rep_cluster_2283 | - | - | YES | NO | 1 | 0,5131392566 | 1c0d87ff4e5f818664e18fa67535a05d | CP026195_00004 | - | MPF_F | NC_021492_00108 | - | - |
| 1433_plasmid_0 | *Phytobacter ursingii* | Pu-PT4f | 25 | 46266 | - | - | PTU-? | SI | NO | 3 | 0,491159815 | 5591434e88609509da515cf105828efb | - | - | - | - | - | - |
| 1433_plasmid_1 | *Phytobacter ursingii* | Pu-PT4f | 26 | 35752 | rep_cluster_2283 | - | - | SI | NO | 5 | 0,5323338554 | a90fd0020e87f7fa7ebbc768780ab37b | CP026195_00004 | - | - | - | - | - |
| 1433_plasmid_2 | *Phytobacter ursingii* | Pu-PT4f | 27 | 39269 | rep_cluster_995 | MOBQ | PTU-Pse23 | NO | SI | 1 | 0,59604268 | 001dd73d49acf76e605467a7f6dc128b | 002480__NC_019220_00009 | NC_020452_00007 | MPF_T | NC_022242_00031 | - | - |
| 1433_plasmid_Unbinned | *Phytobacter ursingii* | Pu-PT4f | 28 | 7233 | - | - | - | NO | NO | 1 | 0,5112678004 | 0792953f30149c85843f3d527af95c00 | - | - | - | - | - | - |
| 14986_plasmid_0 | *Phytobacter diazotrophicus* | Pd-PT1 | 1 | 110132 | IncFII,rep_cluster_2203 | MOBF | PTU-E61 | YES | YES | 13 | 0,5376184942 | d2798ccf29d6ee1afb004c68eb391656 | AJ851089,CP017588_00047 | CP011600_00015 | - | - | - | - |
| 14986_plasmid_1 | *Phytobacter diazotrophicus* | Pd-PT1 | 8 | 24308 | - | - | - | NO | NO | 7 | 0,5202813888 | e73445861c8b81d3d3cade0c3ef0e33d | - | - | - | - | - | - |
| 14986_plasmid_Isolated_0 | *Phytobacter diazotrophicus* | Pd-PT1 | 5 | 4915 | rep_cluster_2335 | MOBP,MOBP | - | NO | NO | 1 | 0,5501525941 | 06c241b350f4ec77cdb6061fab4cbd72 | KU302809_00001 | NC_001848_00006,NC_ | - | - | MOBP | HQ328804 |
| 15009_pilon_plasmid_AA831 | *Phytobacter ursingii* | Pu-PT2 | 2 | 152501 | IncFIC,rep_cluster_2203,rep_cluster_2283 | MOBF | cPTU-24864_0 | YES | NO | 1 | 0,5318522501 | 8c06a1a5aa6bad522ae821debe67ad65 | AF401292,CP017588_00047,CP0261 | CP011600_00015 | MPF_F | NC_014842_00070,NC_014842_000 | - | - |
| 15009_pilon_plasmid_AE809 | *Phytobacter ursingii* | Pu-PT2 | 7 | 36557 | - | - | PTU-E204 | NO | NO | 1 | 0,3475121044 | 7d221a4e83e403ff38a2a48fad214120 | - | - | - | - | - | - |
| 15009_plasmid_3 | *Phytobacter ursingii* | Pu-PT2 | 29 | 5588 | - | - | - | NO | NO | 1 | 0,3024337867 | c9d966d8c793eea02bb1086bc6267275 | - | - | - | - | - | - |
| 15123_plasmid_0 | *Phytobacter diazotrophicus* | Pd-PT1 | 1 | 137784 | IncFII,rep_cluster_2203 | MOBF | PTU-E61 | YES | YES | 21 | 0,5334291355 | e4f1a4d7723006062d9b7aee2fde3794 | AJ851089,CP017588_00047 | CP011600_00015 | - | - | - | - |
| 15682_plasmid_0 | *Phytobacter ursingii* | Pu-PT2 | 2 | 148625 | IncFIC,rep_cluster_2203,rep_cluster_2283 | MOBF | cPTU-24864_0 | YES | NO | 10 | 0,5310210261 | c6f6e9048a1a49c6b1f5f74be5ccdb5a | AF401292,CP017588_00047,CP0261 | CP011600_00015 | MPF_F | NC_014842_00070,NC_014842_000 | - | - |
| 15682_plasmid_Isolated_0 | *Phytobacter ursingii* | Pu-PT2 | 30 | 1066 | - | - | - | NO | NO | 1 | 0,5994371482 | c53aab717694273317fd68df5f197a6c | - | - | - | - | - | - |
| 15682_plasmid_Unbinned | *Phytobacter ursingii* | Pu-PT2 | 7 | 36209 | - | - | - | NO | NO | 1 | 0,3472064956 | c484fac89457bf5e369055021f9a851c | - | - | - | - | - | - |
| 15787_pilon_plasmid_AA831 | *Phytobacter diazotrophicus* | Pd-PT3 | 2 | 187932 | IncFIB,IncFIC,rep_cluster_2203,rep_cluster_2283 | MOBF | cPTU-24864_0 | YES | NO | 1 | 0,5301066343 | 8ecb88f47d1e209e88b8c5d0cc698fb7 | 000107__CP014778_00094,AF40129 | CP011600_00015 | MPF_F | NC_014842_00070,NC_014842_000 | - | - |
| 16004_pilon_plasmid_AA831 | *Phytobacter ursingii* | Pu-PT3 | 31 | 92983 | IncFIB,IncFIC,rep_cluster_2203 | MOBF | cPTU-24864_0 | SI | NO | 1 | 0,5274512545 | 87fc97246afe3bf76e8ce375fb1d7c5f | 000107__CP014778_00094,AF40129 | CP011600_00015 | - | - | - | - |
| 16158_plasmid_0 | *Phytobacter ursingii* | Pu-PT4b | 4 | 207300 | rep_cluster_2283 | - | - | YES | YES | 31 | 0,511384467 | 276ade76c90625980338a7b0eab59b47 | CP026195_00004 | - | MPF_F | NC_021492_00108 | - | - |
| 16158_plasmid_Unbinned | *Phytobacter ursingii* | Pu-PT4b | 16 | 4104 | - | - | - | NO | YES | 1 | 0,4627192982 | 51919f08e2435cecf9c9bee00f4e0410 | - | - | - | - | - | - |
| 16294_plasmid_0 | *Phytobacter ursingii* | Pu-PT2 | 2 | 148625 | IncFIC,rep_cluster_2203,rep_cluster_2283 | MOBF | cPTU-24864_0 | YES | NO | 10 | 0,5310344828 | 012df65c366eb5c93f122c4403f1e431 | AF401292,CP017588_00047,CP0261 | CP011600_00015 | MPF_F | NC_014839_00436,NC_014842_000 | - | - |
| 16294_plasmid_Unbinned | *Phytobacter ursingii* | Pu-PT2 | 7 | 36614 | - | - | - | NO | NO | 1 | 0,3477085268 | 184ee790f9b2b5ec9f922e4319508a02 | - | - | - | - | - | - |
| 16346_plasmid_0 | *Phytobacter diazotrophicus* | Pd-PT2 | 32 | 5015 | rep_cluster_2335 | MOBP,MOBP | - | SI | NO | 1 | 0,5505483549 | 6687332039c3ba1ab4e410605f08d120 | KU302809_00001 | NC_021293_00005,NC_ | - | - | MOBP | HQ328804 |
| 16346_plasmid_Isolated_12 | *Phytobacter diazotrophicus* | Pd-PT2 | 33 | 1053 | - | - | - | SI | NO | 1 | 0,603988604 | 5e7a52f51c4a56c52b46285868afef2d | - | - | - | - | - | - |
| 16346_plasmid_Isolated_20 | *Phytobacter diazotrophicus* | Pd-PT2 | 17 | 3615 | - | - | - | NO | NO | 1 | 0,6033195021 | 8842dc48a62cb6f4b1132a84742477ca | - | - | - | - | - | - |
| 16510_plasmid_1 | *Phytobacter diazotrophicus* | Pd-PT1 | 1 | 89109 | IncFII,rep_cluster_2203 | MOBF | - | YES | YES | 1 | 0,5336497997 | b3029678178d51743e37e65b2e11752a | AJ851089,CP017588_00047 | CP011600_00015 | - | - | - | - |
| 17102_plasmid_0 | *Phytobacter ursingii* | Pu-PT4b | 4 | 202374 | rep_cluster_2283 | - | - | YES | YES | 30 | 0,5125856088 | ecf49fef079095834d892a9e3c41dc92 | CP026195_00004 | - | - | - | - | - |
| 17102_plasmid_Unbinned | *Phytobacter ursingii* | Pu-PT4b | 16 | 4104 | - | - | - | NO | YES | 1 | 0,4627192982 | 51919f08e2435cecf9c9bee00f4e0410 | - | - | - | - | - | - |
| 17108_plasmid_1 | *Phytobacter ursingii* | Pu-PT4b | 4 | 236091 | rep_cluster_2283 | - | - | YES | YES | 1 | 0,5126794329 | 96d4f4161b63c317ce45c58bf7f0da0e | CP026195_00004 | - | MPF_F | NC_021492_00108 | - | - |
| 17108_plasmid_2 | *Phytobacter ursingii* | Pu-PT4b | 12 | 45226 | - | - | - | NO | NO | 1 | 0,5173793835 | 56fd1738777fa56b48031a0edf94fe80 | - | - | - | - | - | - |
| 17110_plasmid_1 | *Phytobacter ursingii* | Pu-PT4d | 9 | 236092 | rep_cluster_2283 | - | - | YES | YES | 1 | 0,5126687901 | 09d7556e3a878f38a574a7132dcd394d | CP026195_00004 | - | - | - | - | - |
| 17232_plasmid_0 | *Phytobacter diazotrophicus* | Pd-PT1 | 1 | 137112 | IncFII,rep_cluster_2203 | MOBF | PTU-E61 | YES | YES | 21 | 0,5346942645 | fbc4dcd08a244e9d88828565860c64d8 | AJ851089,CP017588_00047 | CP011600_00015 | - | - | - | - |
| 17232_plasmid_1 | *Phytobacter diazotrophicus* | Pd-PT1 | 3 | 2572 | rep_cluster_2335 | - | PTU-E52 | NO | NO | 1 | 0,5155520995 | 7f1c4b377d5dc3dc8b920818ea4bf210 | KU302809_00001 | - | - | - | MOB_unknow | NC_017722 |
| 17444_plasmid_0 | *Phytobacter ursingii* | Pu-PT2 | 4 | 148625 | IncFIC,rep_cluster_2203,rep_cluster_2283 | MOBF | cPTU-24864_1 | YES | YES | 10 | 0,5310210261 | d9c935e49a11bdbcede9167ff174c2e4 | AF401292,CP017588_00047,CP0261 | CP011600_00015 | MPF_F | NC_014839_00436,NC_014842_000 | - | - |
| 17444_plasmid_Isolated_0 | *Phytobacter ursingii* | Pu-PT2 | 7 | 36619 | - | - | - | NO | NO | 1 | 0,3476883585 | 5538d3b025e9b52b911e7e053cf4de16 | - | - | - | - | - | - |
| 17458_plasmid_0 | *Phytobacter diazotrophicus* | Pd-PT1 | 1 | 134440 | IncFII,rep_cluster_2203 | MOBF | PTU-E61 | YES | YES | 20 | 0,5344837846 | 8f57b4389016457d15760c440aee40f8 | AJ851089,CP017588_00047 | CP011600_00015 | - | - | - | - |
| 17496_pilon_plasmid_AA831 | *Phytobacter ursingii* | Pu-PT2 | 4 | 152501 | IncFIC,rep_cluster_2203,rep_cluster_2283 | MOBF | cPTU-24864_2 | YES | YES | 1 | 0,5318522501 | 8c06a1a5aa6bad522ae821debe67ad65 | AF401292,CP017588_00047,CP0261 | CP011600_00015 | MPF_F | NC_014842_00070,NC_014842_000 | - | - |
| 17496_pilon_plasmid_AE809 | *Phytobacter ursingii* | Pu-PT2 | 7 | 36575 | - | - | PTU-E204 | NO | NO | 1 | 0,3475051265 | 2d87f91ceb5c469cf336c439453a6ba5 | - | - | - | - | - | - |
| 17614_plasmid_0 | *Phytobacter diazotrophicus* | Pd-PT2 | 5 | 5015 | rep_cluster_2335 | MOBP,MOBP,M | PTU-E3 | NO | NO | 1 | 0,5481555334 | 945717c38405fafe6991c9346ed4abcc | KU302809_00001 | CP041059_00006,NC_0 | - | - | MOBP | HQ328804 |
| 17956_pilon_plasmid_novel_8578 | *Phytobacter diazotrophicus* | Pd-PT5 | 34 | 25736 | IncFIB | - | PTU-? | SI | NO | 1 | 0,5199720236 | 85786f651265ec15dc49f953336bc34e | 000107__CP014778_00094 | - | - | - | - | - |
| 17956_plasmid_2 | *Phytobacter diazotrophicus* | Pd-PT5 | 2 | 151132 | rep_cluster_2203,rep_cluster_2283 | - | - | YES | NO | 1 | 0,512684276 | 5a280026bab2601849cb9dc35ef10569 | CP017588_00047,CP026195_00004 | - | - | - | - | - |
| 1818.2_plasmid_1 | *Phytobacter ursingii* | Pu-PT4i | 35 | 193759 | rep_cluster_2283 | - | - | SI | SI | 1 | 0,5125594166 | 1c05cf3984d5f2cb44dbe6a1107ce763 | CP026195_00004 | - | - | - | - | - |
| 18618_plasmid_AA831_1 | *Phytobacter diazotrophicus* | Pd-PT7 | 2 | 141248 | rep_cluster_2283 | - | - | YES | NO | 1 | 0,5164037721 | 4623b1c20693763d41d137e91231bd90 | CP026195_00004 | - | MPF_F | NC_014842_00070,NC_014842_000 | - | - |
| 18618_plasmid_AA831_2 | *Phytobacter diazotrophicus* | Pd-PT7 | 36 | 85873 | IncFIB | - | - | SI | NO | 1 | 0,514073108 | 96685d09d03887d07fbf58f520a38284 | 000107__CP014778_00094 | - | - | - | - | - |
| 18674_plasmid_0 | *Phytobacter diazotrophicus* | Pd-PT1 | 1 | 135903 | IncFII,rep_cluster_2203 | MOBF | PTU-E61 | YES | YES | 20 | 0,5347637653 | aee6cc8138d527269b6b9bf6ea182036 | AJ851089,CP017588_00047 | CP011600_00015 | - | - | - | - |
| 18674_plasmid_1 | *Phytobacter diazotrophicus* | Pd-PT1 | 3 | 2572 | rep_cluster_2335 | - | PTU-E76 | NO | NO | 1 | 0,515163297 | cc16914fe32083881833302b981242b8 | KU302809_00001 | - | - | - | MOB_unknow | NC_017722 |
| 18681_plasmid_1 | *Phytobacter diazotrophicus* | Pd-PT1 | 1 | 153259 | IncFII,rep_cluster_2203 | MOBF | PTU-E61 | YES | YES | 1 | 0,5353943325 | ecf1f6d1eb0c7dbb7462fc7cd94406ab | AJ851089,CP017588_00047 | CP011600_00015 | - | - | - | - |
| 18732_plasmid_0 | *Phytobacter diazotrophicus* | Pd-PT1 | 1 | 135043 | IncFII,rep_cluster_2203 | MOBF | PTU-E61 | YES | YES | 23 | 0,5347704065 | ffc8742c9405ded60389e4e113d7cc77 | AJ851089,CP017588_00047 | CP011600_00015 | - | - | - | - |
| 18732_plasmid_1 | *Phytobacter diazotrophicus* | Pd-PT1 | 37 | 4935 | - | - | - | SI | NO | 2 | 0,6192502533 | 5a8702b8c3adfccfc623ef683bb1b1fa | - | - | - | - | - | - |
| 18732_plasmid_Unbinned | *Phytobacter diazotrophicus* | Pd-PT1 | 38 | 3233 | - | MOBP | PTU-E3 | NO | NO | 1 | 0,4893287968 | df07423c233e2fd4db58b889474d1385 | - | NC_013090_00004 | - | - | - | - |
| 18754_plasmid_0 | *Phytobacter diazotrophicus* | Pd-PT2 | 5 | 5015 | rep_cluster_2335 | MOBP,MOBP,M | PTU-E3 | NO | NO | 1 | 0,5503489531 | 19ce92e89246d6236ae94d4d73951708 | KU302809_00001 | NC_011404_00002,NC_ | - | - | MOBP | HQ328804 |
| 18791_plasmid_0 | *Phytobacter diazotrophicus* | Pd-PT2 | 5 | 5015 | rep_cluster_2335 | MOBP,MOBP | PTU-E3 | NO | NO | 1 | 0,5483549352 | 729291f793aea7aa2020bec214dc80ed | KU302809_00001 | NC_021293_00005,NC_ | - | - | MOBP | HQ328804 |
| 18828_plasmid_1 | *Phytobacter diazotrophicus* | Pd-PT1a | 1 | 150191 | IncFII,rep_cluster_2203 | MOBF | PTU-E61 | YES | YES | 1 | 0,5353583104 | bd07eb5c10c67211a5f11f2d64623ef4 | AJ851089,CP017588_00047 | CP011600_00015 | - | - | - | - |
| 19131_plasmid_0 | *Phytobacter diazotrophicus* | Pd-PT1 | 1 | 134440 | IncFII,rep_cluster_2203 | MOBF | PTU-E61 | YES | YES | 20 | 0,5344837846 | 8ffec0d37136f1ffd4bc0fc3c1ad0d95 | AJ851089,CP017588_00047 | CP011600_00015 | - | - | - | - |
| 192_plasmid_0 | *Phytobacter diazotrophicus* | Pd-PT3 | 2 | 243973 | IncFIC,IncX5,rep_cluster_2203 | MOBF,MOBP | cPTU-24864_2 | YES | NO | 31 | 0,5207789387 | c54b520fa2c00e83b3bca77398b07745 | AF401292,000226__MF062700,CP01 | CP011600_00015,NC_0 | MPF_T | NC_014842_00070,NC_014842_000 | - | - |
| 192_plasmid_Unbinned | *Phytobacter diazotrophicus* | Pd-PT3 | 5 | 7971 | rep_cluster_2335,rep_cluster_2358 | MOBP,MOBP | PTU-E3 | NO | NO | 2 | 0,5176263957 | 4a70741cde733788d6701ed1ee9a70a4 | KJ541069_00010,CP000974_00005 | NC_021293_00005,NC_ | - | - | - | - |
| 19278_plasmid_1 | *Phytobacter ursingii* | Pu-PT4a | 4 | 219630 | rep_cluster_2283 | - | - | YES | YES | 1 | 0,5137230797 | bbd4d77029ae47332819e7bee13328ad | CP026195_00004 | - | MPF_F | NC_021492_00108 | - | - |
| 19278_plasmid_2 | *Phytobacter ursingii* | Pu-PT4a | 4 | 156945 | rep_cluster_2283 | - | - | YES | YES | 1 | 0,5019592851 | ce946c8e6b03282248471a2832708bab | CP026195_00004 | - | MPF_F | NC_021492_00108 | - | - |
| 19278_plasmid_3 | *Phytobacter ursingii* | Pu-PT4a | 12 | 45081 | - | - | - | NO | NO | 1 | 0,5170692753 | 9825bb0f9dcaa1cb9d98b90dd3fe7fae | - | - | - | - | - | - |
| 19536_plasmid_0 | *Phytobacter diazotrophicus* | Pd-PT2 | 5 | 5015 | rep_cluster_2335 | MOBP,MOBP | - | NO | NO | 1 | 0,5483549352 | 729291f793aea7aa2020bec214dc80ed | KU302809_00001 | NC_021293_00005,NC_ | - | - | MOBP | HQ328804 |
| 20006_plasmid_0 | *Phytobacter diazotrophicus* | Pd-PT1 | 1 | 136907 | IncFII,rep_cluster_2203 | MOBF | PTU-E61 | YES | YES | 21 | 0,5345599568 | 86c76502dcd8eb26fb13f3913d4a1ae0 | AJ851089,CP017588_00047 | CP011600_00015 | - | - | - | - |
| 20006_plasmid_1 | *Phytobacter diazotrophicus* | Pd-PT1 | 3 | 2572 | rep_cluster_2335 | - | - | NO | NO | 1 | 0,5171073095 | 36f769eba76425ba7b8d68db9961e69c | KU302809_00001 | - | - | - | MOB_unknow | NC_017722 |
| 20165_plasmid_0 | *Phytobacter diazotrophicus* | | 39 | 4525 | ColRNAI_rep_cluster_1987 | MOBP,MOBP | PTU-E3 | NO | NO | 1 | 0,5440883978 | e0fa65f55ed117d252eae4c59ecd8f09 | CP041116_00002 | NC_001848_00006,NC_ | - | - | MOBP | CP007070 |
| 20165_plasmid_1 | *Phytobacter diazotrophicus* | | 40 | 59320 | - | - | - | NO | NO | 5 | 0,5115812542 | 3d351a09f5a9a95b2a955ad1e4952567 | - | - | MPF_F | NC_021492_00108,NC_014107_001 | - | - |
| 228_plasmid_AA831 | *Phytobacter diazotrophicus* | Pd-PT4 | 2 | 190151 | IncFIB,IncFIC,rep_cluster_2203,rep_cluster_2283 | MOBF | cPTU-24864_3 | YES | NO | 1 | 0,5217274692 | e25a0661096f3ca764c6dbf2cdb95869 | 000107__CP014778_00094,AF40129 | CP011600_00015 | MPF_F | NC_014842_00070,NC_014842_000 | - | - |
| 248_plasmid_3 | *Phytobacter diazotrophicus* | Pu-PT4c | 41 | 81708 | IncX5 | MOBP | PTU-X5 | SI | NO | 1 | 0,5181010427 | 6f184a509b5cf5d8325ecbdb4faba96f | 000226__MF062700 | NC_019096_00001 | MPF_T | NC_006143_00077,NC_023277_001 | - | - |
| 248_plasmid_AA519 | *Phytobacter diazotrophicus* | Pu-PT4c | 42 | 4936 | rep_cluster_2335 | MOBP,MOBP,M | - | NO | NO | 1 | 0,5490275527 | d56590383fe74b4a33a7f241eee25d9d | KU302809_00001 | NC_021293_00005,NC_ | - | - | MOBP | HQ328804 |
| 248_plasmid_AA831 | *Phytobacter diazotrophicus* | Pu-PT4c | 2 | 193847 | IncFIC,rep_cluster_2203 | MOBF | cPTU-24864_4 | YES | NO | 1 | 0,5311044277 | 7e792725221647d14d0dfae08fccffb0 | AF401292,CP017588_00047 | CP011600_00015 | MPF_F | NC_014842_00070,NC_014842_000 | - | - |
| 290_plasmid_0 | *Phytobacter diazotrophicus* | Pd-PT3 | 2 | 114249 | IncFIC,rep_cluster_2203,rep_cluster_2283 | - | cPTU-24864_5 | YES | NO | 7 | 0,5279258462 | d16cdbabe007713c6315e49592955184 | AF401292,CP017588_00047,CP0261 | - | MPF_F | NC_014839_00436,NC_014842_000 | - | - |
| 290_plasmid_1 | *Phytobacter diazotrophicus* | Pd-PT3 | 5 | 5015 | rep_cluster_2335 | MOBP,MOBP | PTU-E3 | NO | NO | 1 | 0,5497507478 | e7e0ce7607029487bb43673a3efde0bf | KU302809_00001 | NC_001848_00006,NC_ | - | - | MOBP | HQ328804 |
| 296_plasmid_AA831_1 | *Phytobacter diazotrophicus* | Pd-PT3 | 2 | 135763 | IncFIC,rep_cluster_2203,rep_cluster_2283 | - | cPTU-24864_6 | YES | NO | 1 | 0,5319785214 | b7b37d0175878b31d5a516c32a2c6f69 | AF401292,CP017588_00047,CP0261 | - | MPF_F | NC_014842_00072,NC_014839_004 | - | - |
| 296_plasmid_AA831_2 | *Phytobacter diazotrophicus* | Pd-PT3 | 2 | 123107 | IncFIC,rep_cluster_2203,rep_cluster_2283 | - | cPTU-24864_7 | YES | NO | 1 | 0,5349817638 | 5ba4f0bfb30aafd77755fd1a3dc22980 | AF401292,CP017588_00047,CP0261 | - | MPF_F | NC_014842_00072,NC_014839_004 | - | - |
| 3234_plasmid_0 | *Phytobacter diazotrophicus* | Pd-PT1 | 1 | 121659 | IncFII,rep_cluster_2203 | MOBF | - | YES | YES | 21 | 0,5381599388 | b90f7a2d85643a7b98e2c0b3b698e15c | AJ851089,CP017588_00047 | CP011600_00015 | - | - | - | - |

| | | | | | | | | | | | | | | | | | | |
|---|---|---|---|---|---|---|---|---|---|---|---|---|---|---|---|---|---|---|
| 3234_plasmid_1 | *Phytobacter diazotrophicus* | Pd-PT1 | 6 | 37777 | - | - | - | NO | NO | 9 | 0,5055192313 | 7dc2c47059cd00a01915d2e2c3b9da7f | - | - | - | - | - | - |
| 3234_plasmid_2 | *Phytobacter diazotrophicus* | Pd-PT1 | 3 | 2572 | rep_cluster_2335 | - | - | NO | NO | 1 | 0,515163297 | f425c45f8664918cc3d22bf29ee0874b | KU302809_00001 | - | - | - | MOB_unknow | NC_017722 |
| 335_plasmid_AA831 | *Phytobacter diazotrophicus* | Pd-PT6 | 2 | 120684 | rep_cluster_2283 | - | CPTU-24864_0 | YES | NO | 1 | 0,5198949322 | f3ebce4072fc92c9a02f402b5472833b | CP026195_00004 | - | MPF_T | NC_008612_00190 | - | - |
| 386_plasmid_AA831 | *Phytobacter diazotrophicus* | | 2 | 180098 | IncFIB,IncFIC,rep_cluster_2203,rep_cluster_2283 | MOBF | cPTU-24864_7 | YES | NO | 1 | 0,5347866162 | c4d440462e728d6c7b7fc523e36a256c | 000107__CP014778_00094,AF40129[illegible] | CP011600_00015 | MPF_F | NC_014842_00070,NC_014842_000 | - | - |
| 4660_plasmid_1 | *Phytobacter ursingii* | Pu-PT4b | 12 | 45301 | - | - | - | NO | NO | 1 | 0,5174720205 | d420f2a7c52b7966a919110f6044ac1d | - | - | - | - | - | - |
| 4660_plasmid_AA831 | *Phytobacter ursingii* | Pu-PT4b | 9 | 117783 | rep_cluster_2283 | - | - | YES | YES | 1 | 0,5134102545 | 25ed5d560058ee28e2951d4fffe83e6a | CP026195_00004 | - | MPF_F | NC_021492_00108 | - | - |
| 487_plasmid_1 | *Phytobacter diazotrophicus* | Pd-PT1 | 1 | 151803 | IncFII,rep_cluster_2203 | MOBF | PTU-E61 | YES | YES | 1 | 0,5361949369 | d5e0daffb637f09652a0601da8a337c2 | AJ851089,CP017588_00047 | CP011600_00015 | - | - | - | - |
| 487_plasmid_2 | *Phytobacter diazotrophicus* | Pd-PT1 | 44 | 43436 | - | - | - | NO | NO | 1 | 0,5023713049 | 2a442b7348d5f3a1374a89b39681677c | - | - | - | - | - | - |
| 5218_plasmid | *Phytobacter ursingii* | Pu-PT4 | 4 | 191561 | rep_cluster_2283 | - | - | YES | YES | 1 | 0,5118943835 | 5fc660e00337d217c72375e7a77c8642 | CP026195_00004 | - | MPF_F | NC_021492_00108 | - | - |
| 522_plasmid | *Phytobacter diazotrophicus* | Pd-PT1 | 1 | 142858 | IncFII,rep_cluster_2203 | MOBF | - | YES | YES | 1 | 0,5381777709 | ac1c02e619ddd9d8801198997bf814fc | AJ851089,CP017588_00047 | CP011600_00015 | - | - | - | - |
| 5691_plasmid_1 | *Phytobacter ursingii* | Pu-PT4e | 11 | 249466 | IncFIB,IncHI1B,rep_cluster_2283 | - | - | YES | YES | 1 | 0,5023770774 | 51ccaa211edd43e0f33acb6cf0da2d64 | CP024497_00001,JN420336,CP0261[illegible] | - | MPF_F | NC_021492_00108 | - | - |
| 5691_plasmid_2 | *Phytobacter ursingii* | Pu-PT4e | 17 | 82510 | - | - | - | NO | NO | 1 | 0,5507817234 | acac3f30853a4aa6757b62e17c38e52a | - | - | - | - | - | - |
| 5691_plasmid_AA046 | *Phytobacter ursingii* | Pu-PT4h | 10 | 96143 | IncFII,rep_cluster_2183 | MOBF | CPTU-33115_1 | NO | NO | 1 | 0,5165846708 | 67eca94133b6f8a321179892175062bd | 000129__CP018340,CP033468_0000 | NC_021501_00073 | MPF_F | NC_021501_00097,NC_006323_000 | - | - |
| 5901_pilon_plasmid_AA919 | *Phytobacter ursingii* | Pu-PT4h | 45 | 69523 | IncP | MOBP | PTU-P1 | SI | SI | 1 | 0,6216360054 | dd80651ce9b5f47fde31b325aeb09fa8 | 000177__AB237782_00014 | NC_001735_00050 | MPF_T | NC_001735_00049,NC_008459_000 | MOBP | NZ_CP011654 |
| 5901_plasmid_AA831_1 | *Phytobacter ursingii* | Pu-PT4h | 9 | 117782 | rep_cluster_2283 | - | - | YES | YES | 1 | 0,5133891427 | 3bf4f8d6f9b0befcb0e0616087c0cfdf | CP026195_00004 | - | MPF_F | NC_021492_00108 | - | - |
| 5901_plasmid_AA831_2 | *Phytobacter ursingii* | Pu-PT4h | 46 | 19161 | IncX2 | - | - | SI | NO | 1 | 0,5117686968 | 1e108f313d9180d50f08eb85d4f5380a | 000219__NC_005923_00001 | - | - | - | MOB_unknow | U40259 |
| 6322_plasmid_0 | *Phytobacter diazotrophicus* | Pd-PT1 | 14 | 14409 | - | - | - | NO | NO | 4 | 0,5140537164 | 76579f5a6e278d02cfb33060cda698dc | - | - | - | - | - | - |
| 6322_plasmid_1 | *Phytobacter diazotrophicus* | Pd-PT1 | 1 | 111589 | IncFII,rep_cluster_2203 | MOBF | PTU-E61 | YES | YES | 13 | 0,5379383273 | 118feb930bbe6a34bf86e26f9e0f9928 | AJ851089,CP017588_00047 | CP011600_00015 | - | - | - | - |
| 6322_plasmid_2 | *Phytobacter diazotrophicus* | Pd-PT1 | 8 | 22699 | - | - | - | NO | NO | 6 | 0,5252654302 | 51f8f619add07083dbcca67e94b223a3 | - | - | - | - | - | - |
| 6322_plasmid_3 | *Phytobacter diazotrophicus* | Pd-PT1 | 15 | 17005 | - | - | - | NO | NO | 3 | 0,5256101147 | c8c58b89c614b724be2c8de265282488 | - | - | - | - | - | - |
| 6322_plasmid_4 | *Phytobacter diazotrophicus* | Pd-PT1 | 3 | 2572 | rep_cluster_2335 | - | - | NO | NO | 1 | 0,5136080871 | e60ec5f3690d81a9a334a1a159dabe34 | KU302809_00001 | - | - | - | MOB_unknow | NC_017722 |
| 635_plasmid_3 | *Phytobacter ursingii* | Pu-PT4d | 47 | 21725 | - | - | - | NO | NO | 1 | 0,5147986191 | 2a99a1350b01d20059a3c0583d9e61aa | - | - | - | - | - | - |
| 635_plasmid_AA739 | *Phytobacter ursingii* | Pu-PT4d | 48 | 379426 | IncHI2A,rep_cluster_1088 | MOBH | PTU-HI2 | SI | SI | 1 | 0,4682915773 | dc91d5d74b493ba8018760792022bdf5 | BX664015,000340__KU353730 | NC_012555_00231 | MPF_F | NC_005211_00200,NC_005211_002[illegible] | MOBH | NC_017500 |
| 635_plasmid_AA831 | *Phytobacter ursingii* | Pu-PT4d | 9 | 209584 | rep_cluster_2283 | - | - | YES | YES | 1 | 0,5110981754 | e1e4580337b7484604b1915c2f05a3d8 | CP026195_00004 | - | MPF_F | NC_021492_00108 | - | - |
| 7270_plasmid_1 | *Phytobacter diazotrophicus* | Pd-PT1 | 1 | 151803 | IncFII,rep_cluster_2203 | MOBF | PTU-E61 | YES | YES | 1 | 0,5362212868 | c765e8882084e389d84628e8527d4104 | AJ851089,CP017588_00047 | CP011600_00015 | - | - | - | - |
| 7270_plasmid_2 | *Phytobacter diazotrophicus* | Pd-PT1 | 6 | 79730 | - | - | - | NO | NO | 1 | 0,5121911451 | 51ac64461a4499440c2c771b94ef7e9b | - | - | - | - | - | - |
| 835_plasmid_0 | *Phytobacter diazotrophicus* | Pd-PT1 | 1 | 112646 | IncFII,rep_cluster_2203 | MOBF | PTU-E61 | YES | YES | 14 | 0,5378530973 | ade4e1014a9d6f3707110a2611a305cd | AJ851089,CP017588_00047 | CP011600_00015 | - | - | - | - |
| 835_plasmid_1 | *Phytobacter diazotrophicus* | Pd-PT1 | 8 | 22699 | - | - | - | NO | NO | 6 | 0,5252654302 | 4d1091bda0619be33b631ae2728a6f10 | - | - | - | - | - | - |
| 835_plasmid_2 | *Phytobacter diazotrophicus* | Pd-PT1 | 3 | 2572 | rep_cluster_2335 | - | - | NO | NO | 1 | 0,5171073095 | 36f769eba76425ba7b8d68db9961e69c | KU302809_00001 | - | - | - | MOB_unknow | NC_017722 |

| predicted_mobility | mash_nearest_n | mash_neighbor_ | mash_neighbor_identification | primary_clus | secondary_cluster_id | predicted_host_ra | predicted_host_range_overall_name | observed_host_range_ncbi_rank | observed_host_range_ncbi_name | reported_host_range_lit_rank | reported_host_range_lit_name | associated_pmid |
|---|---|---|---|---|---|---|---|---|---|---|---|---|
| non-mobilizable | CP037442 | 0,0723061 | Klebsiella sp. PO552 | AA815 | AJ183 | order | Enterobacterales | order | Enterobacterales | genus | Salmonella | 18606786 |
| conjugative | CP023554 | 0,0547827 | Klebsiella pneumoniae subsp. pneumoniae | AA046 | AH633 | order | Enterobacterales | order | Enterobacterales | order | Enterobacterales | 11254626; 20547789; 19482926; 15781495; 2085 |
| non-mobilizable | CP015865 | 0,295981 | Vibrio campbellii CAIM 519 = NBRC 15631 | AE224 | AN954 | - | - | - | - | - | - | - |
| non-mobilizable | CP026198 | 0,136948 | Enterobacteriaceae bacterium ENNIH3 | AA831 | AJ214 | - | - | - | - | - | - | - |
| mobilizable | MH399264 | 0,0586096 | Enterobacter cloacae | AA739 | AJ059 | order | Enterobacterales | order | Enterobacterales | family | Enterobacteriaceae | 20851899 |
| mobilizable | - | 1 | - | - | - | multi-phylla | Actinomycetota,Bacillota,Pseudomonadota | multi-phylla | Actinomycetota,Bacillota,Pseudomonadota | order | Enterobacterales | 20008783 |
| mobilizable | AP018757 | 0,0671564 | Metakosakonia sp. MRY16-398 | AA831 | AJ213 | order | Enterobacterales | order | Enterobacterales | family | Enterobacteriaceae | 20851899 |
| non-mobilizable | CP015865 | 0,295981 | Vibrio campbellii CAIM 519 = NBRC 15631 | AE224 | AN954 | - | - | - | - | - | - | - |
| non-mobilizable | CP031654 | 1 | Escherichia coli | AA379 | AI397 | - | - | - | - | - | - | - |
| mobilizable | - | 1 | - | - | - | multi-phylla | Actinomycetota,Bacillota,Pseudomonadota | multi-phylla | Actinomycetota,Bacillota,Pseudomonadota | order | Enterobacterales | 20008783 |
| mobilizable | AP018757 | 0,0671564 | Metakosakonia sp. MRY16-398 | AA831 | AJ213 | order | Enterobacterales | order | Enterobacterales | family | Enterobacteriaceae | 20851899 |
| non-mobilizable | CP015865 | 0,295981 | Vibrio campbellii CAIM 519 = NBRC 15631 | AE224 | AN954 | - | - | - | - | - | - | - |
| mobilizable | - | 1 | - | - | - | multi-phylla | Actinomycetota,Bacillota,Pseudomonadota | multi-phylla | Actinomycetota,Bacillota,Pseudomonadota | order | Enterobacterales | 20008783 |
| conjugative | CP018366 | 0,0346987 | Klebsiella pneumoniae | AA046 | AH632 | order | Enterobacterales | order | Enterobacterales | family | Enterobacteriaceae | 20851899; 20547789 |
| non-mobilizable | CP026198 | 0,0480354 | Enterobacteriaceae bacterium ENNIH3 | AA831 | AJ214 | order | Enterobacterales | order | Enterobacterales | order | Enterobacterales | 11254626; 19482926; 15781495; 20851899; 1625 |
| conjugative | CP018366 | 0,0492808 | Klebsiella pneumoniae | AA046 | AH632 | order | Enterobacterales | order | Enterobacterales | family | Enterobacteriaceae | 20851899; 20547789 |
| non-mobilizable | CP042868 | 0,0487413 | Escherichia coli | AA405 | AI443 | order | Enterobacterales | order | Enterobacterales | order | Enterobacterales | 18606786; 11254626; 19482926; 15781495; 2085 |
| non-mobilizable | NC_019984 | 0,00701675 | Citrobacter freundii | AC288 | AL406 | - | - | - | - | - | - | - |
| mobilizable | CP040696 | 0,056983 | Citrobacter freundii | AA739 | AJ059 | order | Enterobacterales | order | Enterobacterales | family | Enterobacteriaceae | 20851899 |
| non-mobilizable | CP031371 | 0,170926 | Klebsiella pneumoniae | AG327 | AQ356 | - | - | - | - | - | - | - |
| mobilizable | MH399264 | 0,056983 | Enterobacter cloacae | AA739 | AJ059 | order | Enterobacterales | order | Enterobacterales | family | Enterobacteriaceae | 20851899 |
| non-mobilizable | CP036189 | 0,203604 | Klebsiella pneumoniae | AB048 | AJ599 | - | - | - | - | - | - | - |
| non-mobilizable | CP036189 | 0,161822 | Klebsiella pneumoniae | AB048 | AJ599 | - | - | - | - | - | - | - |
| non-mobilizable | CP031654 | 1 | Escherichia coli | AA379 | AI397 | - | - | - | - | - | - | - |
| mobilizable | AP018757 | 0,0680698 | Metakosakonia sp. MRY16-398 | AA831 | AJ213 | order | Enterobacterales | order | Enterobacterales | family | Enterobacteriaceae | 20851899 |
| mobilizable | AP018757 | 0,0671564 | Metakosakonia sp. MRY16-398 | AA831 | AJ213 | order | Enterobacterales | order | Enterobacterales | family | Enterobacteriaceae | 20851899 |
| non-mobilizable | CP015865 | 0,295981 | Vibrio campbellii CAIM 519 = NBRC 15631 | AE224 | AN954 | - | - | - | - | - | - | - |
| mobilizable | - | 1 | - | - | - | multi-phylla | Actinomycetota,Bacillota,Pseudomonadota | multi-phylla | Actinomycetota,Bacillota,Pseudomonadota | order | Enterobacterales | 20008783 |
| mobilizable | NC_012555 | 0,0639874 | Enterobacter cloacae | AA739 | AJ059 | order | Enterobacterales | order | Enterobacterales | family | Enterobacteriaceae | 20851899 |
| conjugative | CP023419 | 0,00181236 | Klebsiella pneumoniae | AA002 | AH539 | phylum | Pseudomonadota | order | Enterobacterales | phylum | Pseudomonadota | 25933288; 22083465; 17698626; 20851899 |
| conjugative | CP018366 | 0,0346987 | Klebsiella pneumoniae | AA046 | AH632 | order | Enterobacterales | order | Enterobacterales | family | Enterobacteriaceae | 20851899; 20547789 |
| non-mobilizable | CP026189 | 0,0403101 | Enterobacteriaceae bacterium ENNIH2 | AA831 | AJ215 | family | Enterobacteriaceae | family | Enterobacteriaceae | - | - | - |
| non-mobilizable | CP013942 | 0,0470041 | Cronobacter malonaticus LMG 23826 | AA832 | AJ216 | - | - | - | - | - | - | - |
| non-mobilizable | CP011600 | 0,0807479 | Phytobacter ursingii | AA831 | AJ213 | family | Enterobacteriaceae | family | Enterobacteriaceae | - | - | - |
| conjugative | MF564290 | 0,0305785 | Pseudomonas Pu-PTtida | AC297 | AL423 | phylum | Pseudomonadota | phylum | Pseudomonadota | - | - | - |
| non-mobilizable | CP036189 | 0,12101 | Klebsiella pneumoniae | AB048 | AJ599 | - | - | - | - | - | - | - |
| mobilizable | MH399264 | 0,0588483 | Enterobacter cloacae | AA739 | AJ059 | order | Enterobacterales | order | Enterobacterales | family | Enterobacteriaceae | 20851899 |
| non-mobilizable | CP011600 | 0,138572 | Phytobacter ursingii | AA831 | AJ213 | - | - | - | - | - | - | - |
| mobilizable | CP010381 | 0,00208065 | Enterobacter hormaechei subsp. steigerwaltii | AA519 | AI689 | multi-phylla | Actinomycetota,Bacillota,Pseudomonadota | multi-phylla | Actinomycetota,Bacillota,Pseudomonadota | order | Enterobacterales | 20008783 |
| conjugative | CP011600 | 0,0123533 | Phytobacter ursingii | AA831 | AJ213 | order | Enterobacterales | order | Enterobacterales | family | Enterobacteriaceae | 28842132 |
| non-mobilizable | KX833210 | 0,043179 | Salmonella enterica subsp. enterica serovar T | AE809 | AO667 | - | - | - | - | - | - | - |
| non-mobilizable | CP031076 | 0,295981 | Bacillus mycoides | AH510 | AR566 | - | - | - | - | - | - | - |
| mobilizable | MH399264 | 0,0593303 | Enterobacter cloacae | AA739 | AJ059 | order | Enterobacterales | order | Enterobacterales | family | Enterobacteriaceae | 20851899 |
| conjugative | CP011600 | 0,0128243 | Phytobacter ursingii | AA831 | AJ213 | order | Enterobacterales | order | Enterobacterales | family | Enterobacteriaceae | 28842132 |
| non-mobilizable | CP021884 | 0,0265635 | Alcaligenes faecalis | AD070 | AM497 | - | - | - | - | - | - | - |
| non-mobilizable | KX833210 | 0,0433296 | Salmonella enterica subsp. enterica serovar T | AE809 | AO667 | - | - | - | - | - | - | - |
| conjugative | CP011600 | 0,00340187 | Phytobacter ursingii | AA831 | AJ213 | order | Enterobacterales | order | Enterobacterales | order | Enterobacterales | 11254626; 19482926; 28842132; 15781495; 2085 |
| mobilizable | CP011600 | 0,0378117 | Phytobacter ursingii | AA831 | AJ213 | order | Enterobacterales | order | Enterobacterales | order | Enterobacterales | 11254626; 19482926; 28842132; 15781495; 2085 |
| non-mobilizable | AP018757 | 0,041003 | Metakosakonia sp. MRY16-398 | AA831 | AJ213 | family | Enterobacteriaceae | family | Enterobacteriaceae | - | - | - |
| non-mobilizable | KT207463 | 0,0651085 | Escherichia coli | AD093 | AM524 | - | - | - | - | - | - | - |
| conjugative | CP011600 | 0,0128243 | Phytobacter ursingii | AA831 | AJ213 | order | Enterobacterales | order | Enterobacterales | family | Enterobacteriaceae | 28842132 |
| non-mobilizable | KX833210 | 0,043179 | Salmonella enterica subsp. enterica serovar T | AE809 | AO667 | - | - | - | - | - | - | - |
| mobilizable | CP011049 | 0,0000955247 | Cronobacter sakazakii | AA519 | AI689 | multi-phylla | Actinomycetota,Bacillota,Pseudomonadota | multi-phylla | Actinomycetota,Bacillota,Pseudomonadota | order | Enterobacterales | 20008783 |
| non-mobilizable | CP026198 | 0,203604 | Enterobacteriaceae bacterium ENNIH3 | AA831 | AJ214 | - | - | - | - | - | - | - |
| non-mobilizable | CP028916 | 0,125715 | Klebsiella pneumoniae | AA406 | AI455 | - | - | - | - | - | - | - |
| mobilizable | CP031567 | 0,0665597 | Enterobacter hormaechei | AA739 | AJ053 | order | Enterobacterales | order | Enterobacterales | family | Enterobacteriaceae | 20851899 |
| non-mobilizable | AP018757 | 0,040724 | Metakosakonia sp. MRY16-398 | AA831 | AJ213 | family | Enterobacteriaceae | family | Enterobacteriaceae | - | - | - |
| non-mobilizable | KT207463 | 0,0651085 | Escherichia coli | AD093 | AM524 | - | - | - | - | - | - | - |
| non-mobilizable | AP018757 | 0,0408631 | Metakosakonia sp. MRY16-398 | AA831 | AJ213 | family | Enterobacteriaceae | family | Enterobacteriaceae | - | - | - |
| non-mobilizable | CP003441 | 0,295981 | Borrelia crocidurae str. Achema | AF508 | AP465 | - | - | - | - | - | - | - |
| non-mobilizable | AP018757 | 0,0408631 | Metakosakonia sp. MRY16-398 | AA831 | AJ213 | family | Enterobacteriaceae | family | Enterobacteriaceae | - | - | - |
| mobilizable | CP040696 | 0,0621044 | Citrobacter freundii | AA739 | AJ059 | order | Enterobacterales | order | Enterobacterales | family | Enterobacteriaceae | 20851899 |
| mobilizable | - | 1 | - | - | - | multi-phylla | Actinomycetota,Bacillota,Pseudomonadota | multi-phylla | Actinomycetota,Bacillota,Pseudomonadota | order | Enterobacterales | 20008783 |
| conjugative | CP011600 | 0,0128243 | Phytobacter ursingii | AA831 | AJ213 | order | Enterobacterales | order | Enterobacterales | family | Enterobacteriaceae | 28842132 |
| non-mobilizable | KX833210 | 0,043179 | Salmonella enterica subsp. enterica serovar T | AE809 | AO667 | - | - | - | - | - | - | - |
| mobilizable | MH399264 | 0,0618432 | Enterobacter cloacae | AA739 | AJ059 | order | Enterobacterales | order | Enterobacterales | family | Enterobacteriaceae | 20851899 |
| conjugative | CP011600 | 0,0123533 | Phytobacter ursingii | AA831 | AJ213 | order | Enterobacterales | order | Enterobacterales | family | Enterobacteriaceae | 28842132 |
| non-mobilizable | KX833210 | 0,043179 | Salmonella enterica subsp. enterica serovar T | AE809 | AO667 | - | - | - | - | - | - | - |
| mobilizable | CP011049 | 0,0000955247 | Cronobacter sakazakii | AA519 | AI689 | multi-phylla | Actinomycetota,Bacillota,Pseudomonadota | multi-phylla | Actinomycetota,Bacillota,Pseudomonadota | order | Enterobacterales | 20008783 |
| non-mobilizable | CP038276 | 0,0671564 | Raoultella ornithinolytica | AE107 | AN826 | order | Enterobacterales | order | Enterobacterales | order | Enterobacterales | 11254626; 19482926; 15781495; 20851899; 1625 |
| non-mobilizable | CP026198 | 0,0387085 | Enterobacteriaceae bacterium ENNIH3 | AA831 | AJ214 | order | Enterobacterales | order | Enterobacterales | - | - | - |
| non-mobilizable | AP019384 | 0,0365754 | Enterobacter cloacae subsp. cloacae | AA739 | AJ055 | family | Enterobacteriaceae | family | Enterobacteriaceae | - | - | - |
| non-mobilizable | AP018757 | 0,0172424 | Metakosakonia sp. MRY16-398 | AA831 | AJ213 | family | Enterobacteriaceae | family | Enterobacteriaceae | - | - | - |
| non-mobilizable | CP029448 | 0,0473443 | Serratia marcescens | AE107 | AN824 | order | Enterobacterales | order | Enterobacterales | order | Enterobacterales | 11254626; 19482926; 15781495; 20851899; 1625 |
| mobilizable | CP040696 | 0,0631684 | Citrobacter freundii | AA739 | AJ059 | order | Enterobacterales | order | Enterobacterales | family | Enterobacteriaceae | 20851899 |
| mobilizable | - | 1 | - | - | - | multi-phylla | Actinomycetota,Bacillota,Pseudomonadota | multi-phylla | Actinomycetota,Bacillota,Pseudomonadota | order | Enterobacterales | 20008783 |
| mobilizable | CP040696 | 0,056983 | Citrobacter freundii | AA739 | AJ059 | order | Enterobacterales | order | Enterobacterales | family | Enterobacteriaceae | 20851899 |
| mobilizable | MH399264 | 0,0626325 | Enterobacter cloacae | AA739 | AJ059 | order | Enterobacterales | order | Enterobacterales | family | Enterobacteriaceae | 20851899 |
| non-mobilizable | CP009319 | 0,0719629 | Burkholderia gladioli | AC077 | AL114 | - | - | - | - | - | - | - |
| mobilizable | CP032845 | 0,0064892 | Enterobacter hormaechei | AB050 | AJ603 | multi-phylla | Actinomycetota,Pseudomonadota | multi-phylla | Actinomycetota,Pseudomonadota | - | - | - |
| mobilizable | CP011049 | 0,0000955247 | Cronobacter sakazakii | AA519 | AI689 | multi-phylla | Actinomycetota,Bacillota,Pseudomonadota | multi-phylla | Actinomycetota,Bacillota,Pseudomonadota | order | Enterobacterales | 20008783 |
| mobilizable | CP011049 | 0,0000955247 | Cronobacter sakazakii | AA519 | AI689 | multi-phylla | Actinomycetota,Bacillota,Pseudomonadota | multi-phylla | Actinomycetota,Bacillota,Pseudomonadota | order | Enterobacterales | 20008783 |
| mobilizable | CP040696 | 0,0567566 | Citrobacter freundii | AA739 | AJ059 | order | Enterobacterales | order | Enterobacterales | family | Enterobacteriaceae | 20851899 |
| mobilizable | MH399264 | 0,0618432 | Enterobacter cloacae | AA739 | AJ059 | order | Enterobacterales | order | Enterobacterales | family | Enterobacteriaceae | 20851899 |
| conjugative | AP018757 | 0,0292355 | Metakosakonia sp. MRY16-398 | AA831 | AJ213 | order | Enterobacterales | order | Enterobacterales | family | Enterobacteriaceae | 23114770; 28842132 |
| mobilizable | CP032845 | 0,020747 | Enterobacter hormaechei | AB050 | AJ603 | multi-phylla | Actinomycetota,Bacillota,Pseudomonadota | multi-phylla | Actinomycetota,Bacillota,Pseudomonadota | phylum | Pseudomonadota | 24096417; 20008783 |
| non-mobilizable | CP026189 | 0,0436329 | Enterobacteriaceae bacterium ENNIH2 | AA831 | AJ215 | family | Enterobacteriaceae | family | Enterobacteriaceae | - | - | - |
| non-mobilizable | CP026189 | 0,0440934 | Enterobacteriaceae bacterium ENNIH2 | AA831 | AJ215 | family | Enterobacteriaceae | family | Enterobacteriaceae | - | - | - |
| non-mobilizable | CP003441 | 0,295981 | Borrelia crocidurae str. Achema | AF508 | AP465 | - | - | - | - | - | - | - |
| mobilizable | CP011049 | 0,0000955247 | Cronobacter sakazakii | AA519 | AI689 | multi-phylla | Actinomycetota,Bacillota,Pseudomonadota | multi-phylla | Actinomycetota,Bacillota,Pseudomonadota | order | Enterobacterales | 20008783 |
| mobilizable | CP040696 | 0,0621044 | Citrobacter freundii | AA739 | AJ059 | order | Enterobacterales | order | Enterobacterales | family | Enterobacteriaceae | 20851899 |
| mobilizable | - | 1 | - | - | - | multi-phylla | Actinomycetota,Bacillota,Pseudomonadota | multi-phylla | Actinomycetota,Bacillota,Pseudomonadota | order | Enterobacterales | 20008783 |
| mobilizable | CP038598 | 0,000361208 | Salmonella enterica subsp. enterica serovar H | AB039 | AJ576 | multi-phylla | Actinomycetota,Pseudomonadota | multi-phylla | Actinomycetota,Pseudomonadota | - | - | - |
| non-mobilizable | CP026189 | 0,106047 | Enterobacteriaceae bacterium ENNIH2 | AA831 | AJ215 | - | - | - | - | - | - | - |
| conjugative | CP026189 | 0,0283151 | Enterobacteriaceae bacterium ENNIH2 | AA831 | AJ215 | order | Enterobacterales | order | Enterobacterales | order | Enterobacterales | 11254626; 19482926; 28842132; 15781495; 2085 |
| conjugative | CP032355 | 0,0257292 | Klebsiella variicola | AE974 | AO865 | order | Enterobacterales | order | Enterobacterales | genus | Klebsiella | 23114770 |
| mobilizable | CP011049 | 0,00175922 | Cronobacter sakazakii | AA519 | AI689 | multi-phylla | Actinomycetota,Bacillota,Pseudomonadota | multi-phylla | Actinomycetota,Bacillota,Pseudomonadota | order | Enterobacterales | 20008783 |
| conjugative | CP011600 | 0,0224927 | Phytobacter ursingii | AA831 | AJ213 | order | Enterobacterales | order | Enterobacterales | family | Enterobacteriaceae | 28842132 |
| non-mobilizable | CP011600 | 0,0250805 | Phytobacter ursingii | AA831 | AJ213 | order | Enterobacterales | order | Enterobacterales | family | Enterobacteriaceae | 28842132 |
| mobilizable | CP011049 | 0,0000955247 | Cronobacter sakazakii | AA519 | AI689 | multi-phylla | Actinomycetota,Bacillota,Pseudomonadota | multi-phylla | Actinomycetota,Bacillota,Pseudomonadota | order | Enterobacterales | 20008783 |
| non-mobilizable | CP011600 | 0,0269907 | Phytobacter ursingii | AA831 | AJ213 | order | Enterobacterales | order | Enterobacterales | family | Enterobacteriaceae | 28842132 |
| non-mobilizable | CP011600 | 0,0247621 | Phytobacter ursingii | AA831 | AJ213 | order | Enterobacterales | order | Enterobacterales | family | Enterobacteriaceae | 28842132 |
| mobilizable | AP018757 | 0,0671564 | Metakosakonia sp. MRY16-398 | AA831 | AJ213 | order | Enterobacterales | order | Enterobacterales | family | Enterobacteriaceae | 20851899 |

| | | | | | | | | | | | | |
|---|---|---|---|---|---|---|---|---|---|---|---|---|
| non-mobilizable | CP015865 | 0,295981 | Vibrio campbellii CAIM 519 = NBRC 15631 | AE224 | AN954 | - | - | - | - | - | - | - |
| mobilizable | - | 1 | - | - | - | multi-phylla | Actinomycetota,Bacillota,Pseudomonadota | multi-phylla | Actinomycetota,Bacillota,Pseudomonadota | order | Enterobacterales | 20008783 |
| non-mobilizable | AP018757 | 0,0509537 | Metakosakonia sp. MRY16-398 | AA831 | AJ213 | family | Enterobacteriaceae | family | Enterobacteriaceae | - | - | - |
| conjugative | CP011600 | 0,00387578 | Phytobacter ursingii | AA831 | AJ213 | order | Enterobacterales | order | Enterobacterales | order | Enterobacterales | 11254626; 19482926; 28842132; 15781495; 2085[illegible] |
| non-mobilizable | CP003441 | 0,295981 | Borrelia crocidurae str. Achema | AF508 | AP465 | - | - | - | - | - | - | - |
| non-mobilizable | CP026189 | 0,0400373 | Enterobacteriaceae bacterium ENNIH2 | AA831 | AJ215 | family | Enterobacteriaceae | family | Enterobacteriaceae | - | - | - |
| mobilizable | MH399264 | 0,056983 | Enterobacter cloacae | AA739 | AJ059 | order | Enterobacterales | order | Enterobacterales | family | Enterobacteriaceae | 20851899 |
| non-mobilizable | CP011630 | 0,1233 | Klebsiella oxytoca | AA026 | AH583 | - | - | - | - | - | - | - |
| non-mobilizable | AP018757 | 0,0396325 | Metakosakonia sp. MRY16-398 | AA831 | AJ213 | family | Enterobacteriaceae | family | Enterobacteriaceae | - | - | - |
| mobilizable | NC_012555 | 0,0623675 | Enterobacter cloacae | AA739 | AJ059 | order | Enterobacterales | order | Enterobacterales | family | Enterobacteriaceae | 20851899 |
| non-mobilizable | CP026189 | 0,0491 | Enterobacteriaceae bacterium ENNIH2 | AA831 | AJ215 | order | Enterobacterales | order | Enterobacterales | order | Enterobacterales | 18606786; 11254626; 19482926; 15781495; 2085[illegible] |
| non-mobilizable | CP028919 | 0,295981 | Gemmobacter sp. HYN0069 | AG708 | AQ763 | - | - | - | - | - | - | - |
| conjugative | CP018366 | 0,0346987 | Klebsiella pneumoniae | AA046 | AH632 | order | Enterobacterales | order | Enterobacterales | family | Enterobacteriaceae | 20851899; 20547789 |
| conjugative | KF743818 | 0,00442466 | Bordetella bronchiseptica | AA919 | AJ376 | multi-phylla | Actinomycetota,Pseudomonadota | multi-phylla | Actinomycetota,Pseudomonadota | phylum | Pseudomonadota | 27895009; 25389419; 23980652; 54383; 2884213[illegible] |
| non-mobilizable | CP026189 | 0,0399018 | Enterobacteriaceae bacterium ENNIH2 | AA831 | AJ215 | family | Enterobacteriaceae | family | Enterobacteriaceae | - | - | - |
| mobilizable | CP039313 | 0,0608169 | Enterobacter cloacae | AA055 | AH651 | order | Enterobacterales | order | Enterobacterales | genus | Escherichia | 9218765; 22470007 |
| non-mobilizable | CP015865 | 0,295981 | Vibrio campbellii CAIM 519 = NBRC 15631 | AE224 | AN954 | - | - | - | - | - | - | - |
| mobilizable | MH399264 | 0,0595738 | Enterobacter cloacae | AA739 | AJ059 | order | Enterobacterales | order | Enterobacterales | family | Enterobacteriaceae | 20851899 |
| non-mobilizable | CP026198 | 0,136948 | Enterobacteriaceae bacterium ENNIH3 | AA831 | AJ214 | - | - | - | - | - | - | - |
| non-mobilizable | CP031654 | 1 | Escherichia coli | AA379 | AI397 | - | - | - | - | - | - | - |
| mobilizable | - | 1 | - | - | - | multi-phylla | Actinomycetota,Bacillota,Pseudomonadota | multi-phylla | Actinomycetota,Bacillota,Pseudomonadota | order | Enterobacterales | 20008783 |
| non-mobilizable | CP003441 | 0,295981 | Borrelia crocidurae str. Achema | AF508 | AP465 | - | - | - | - | - | - | - |
| conjugative | CP039271 | 0,0101459 | Salmonella enterica subsp. enterica serovar S[illegible] | AA739 | AJ055 | order | Enterobacterales | order | Enterobacterales | order | Enterobacterales | 20851899 |
| non-mobilizable | CP026198 | 0,0417116 | Enterobacteriaceae bacterium ENNIH3 | AA831 | AJ214 | family | Enterobacteriaceae | family | Enterobacteriaceae | - | - | - |
| mobilizable | MH399264 | 0,056983 | Enterobacter cloacae | AA739 | AJ059 | order | Enterobacterales | order | Enterobacterales | family | Enterobacteriaceae | 20851899 |
| non-mobilizable | CP015865 | 0,295981 | Vibrio campbellii CAIM 519 = NBRC 15631 | AE224 | AN954 | - | - | - | - | - | - | - |
| mobilizable | MH399264 | 0,0588483 | Enterobacter cloacae | AA739 | AJ059 | order | Enterobacterales | order | Enterobacterales | family | Enterobacteriaceae | 20851899 |
| non-mobilizable | CP026198 | 0,136948 | Enterobacteriaceae bacterium ENNIH3 | AA831 | AJ214 | - | - | - | - | - | - | - |
| mobilizable | - | 1 | - | - | - | multi-phylla | Actinomycetota,Bacillota,Pseudomonadota | multi-phylla | Actinomycetota,Bacillota,Pseudomonadota | order | Enterobacterales | 20008783 |
