## Supplementary Figures for "Overlooked *Phytobacter* populations (Enterobacteriaceae) in hospital water systems constitute dynamic reservoirs of antibiotic and metal resistance plasmids"

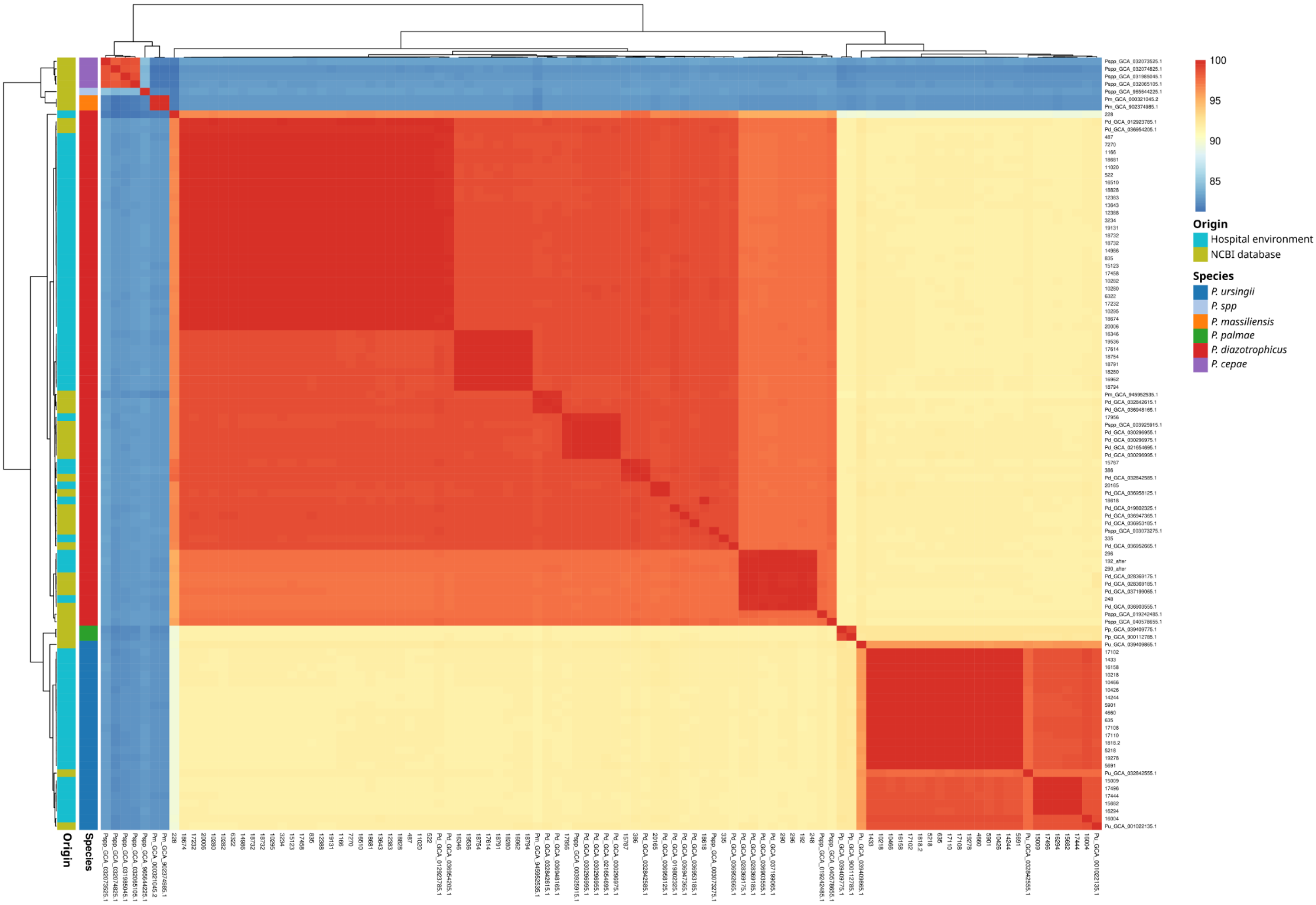


**Supplementary Fig. 1.** Genomic relatedness among hospital-associated and publicly available *Phytobacter* genomes. Heatmap of pairwise average nucleotide identity (ANI) values among 101 genomes, including *P. diazotrophicus*, *P. ursingii*, *P. massiliensis*, *P. palmae*, *P. cepae* and unclassified *Phytobacter* spp. from Ramón y Cajal University Hospital and the NCBI database. Hierarchical clustering dendrograms show relationships among genomes, while annotation bars indicate their origin (hospital environment or NCBI database) and genome-based species assignment.

A.

| | Pd | Pu | Pm | Pp | Candidate A | Candidate B |
|---|---|---|---|---|---|---|
| ***P. diazotrophicus***<br>n = 67 | **98.6**<br>±0.85 | | | | | |
| ***P. ursingii***<br>n = 25 | 91.8<br>±0.10 | **98.9**<br>±1.14 | | | | |
| ***P. massiliensis***<br>n = 2 | 82.8<br>±0.09 | 82.6<br>±0.06 | **100**<br>±0.00 | | | |
| ***P. palmae***<br>n = 2 | 91.6<br>±0.06 | 92.4<br>±0.08 | 82.5<br>±0.00 | **99.0**<br>±0.01 | | |
| **Candidate species A**<br>n = 4 | 82.9<br>±0.19 | 82.7<br>±0.24 | 81.6<br>±0.31 | 82.4<br>±0.26 | **98.5**<br>±0.21 | |
| **Candidate species B**<br>n = 1 | 83.1<br>±0.09 | 83.0<br>±0.06 | 82.0<br>±0.00 | 82.8<br>±0.01 | 84.4<br>±0.30 | **-** |

B.

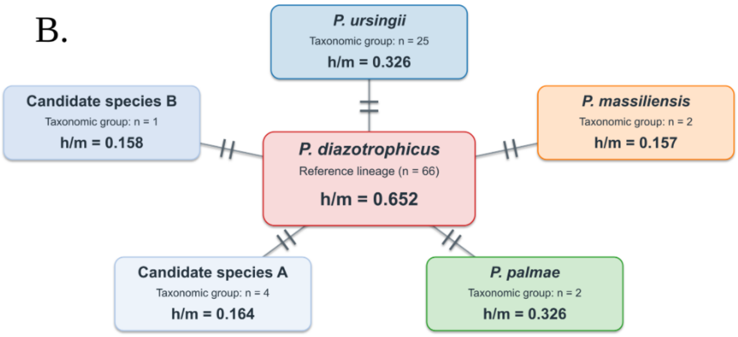


C.

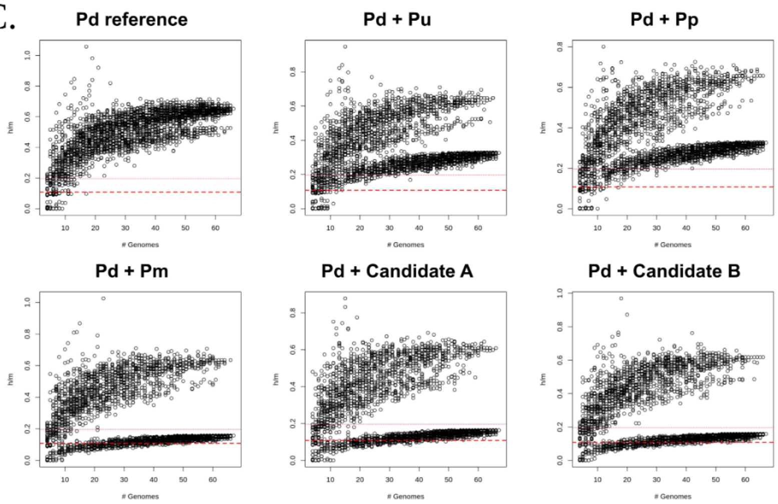


**Supplementary Fig. 2.** Genomic divergence and gene-flow-based species delimitation within the genus *Phytobacter*. (A) Average nucleotide identity (ANI; mean ± SD) within and between four recognised species and two candidate species-level lineages. Within-group ANI was not calculated for candidate species B (one genome). (B) Restricted homologous gene flow inferred by ConSpeciFix using 66 *P. diazotrophicus* genomes as the reference and individually adding one representative genome from each of the other five groups. Numbers indicate final $h/m$ ratios (homoplastic to non-homoplastic polymorphisms) for the full genome sets. Non-reference group sizes indicate the taxonomic dataset, not the number tested. Gene flow among non-reference groups was not directly evaluated. (C) ConSpeciFix plots showing $h/m$ ratios across genome subsets of increasing size. A single curve is consistent with a shared recombination network, whereas the emergence of a second curve with lower $h/m$ ratios upon inclusion of a test genome indicates restricted homologous gene flow with the reference lineage, supporting their distinction as separate biological species. Dashed and dotted red lines indicate average and maximal $h/m$ ratios expected under convergent mutation alone, respectively. Pd, *P. diazotrophicus*; Pu, *P. ursingii*; Pp, *P. palmae*; Pm, *P. massiliensis*. The layout of panels A and B was adapted from Fig. 2 of Cobo-Simón et al. (2023) (**Cobo-Simón et al. 2023**), published under the Creative Commons Attribution 4.0 International licence. All data and analyses shown are from the present study.

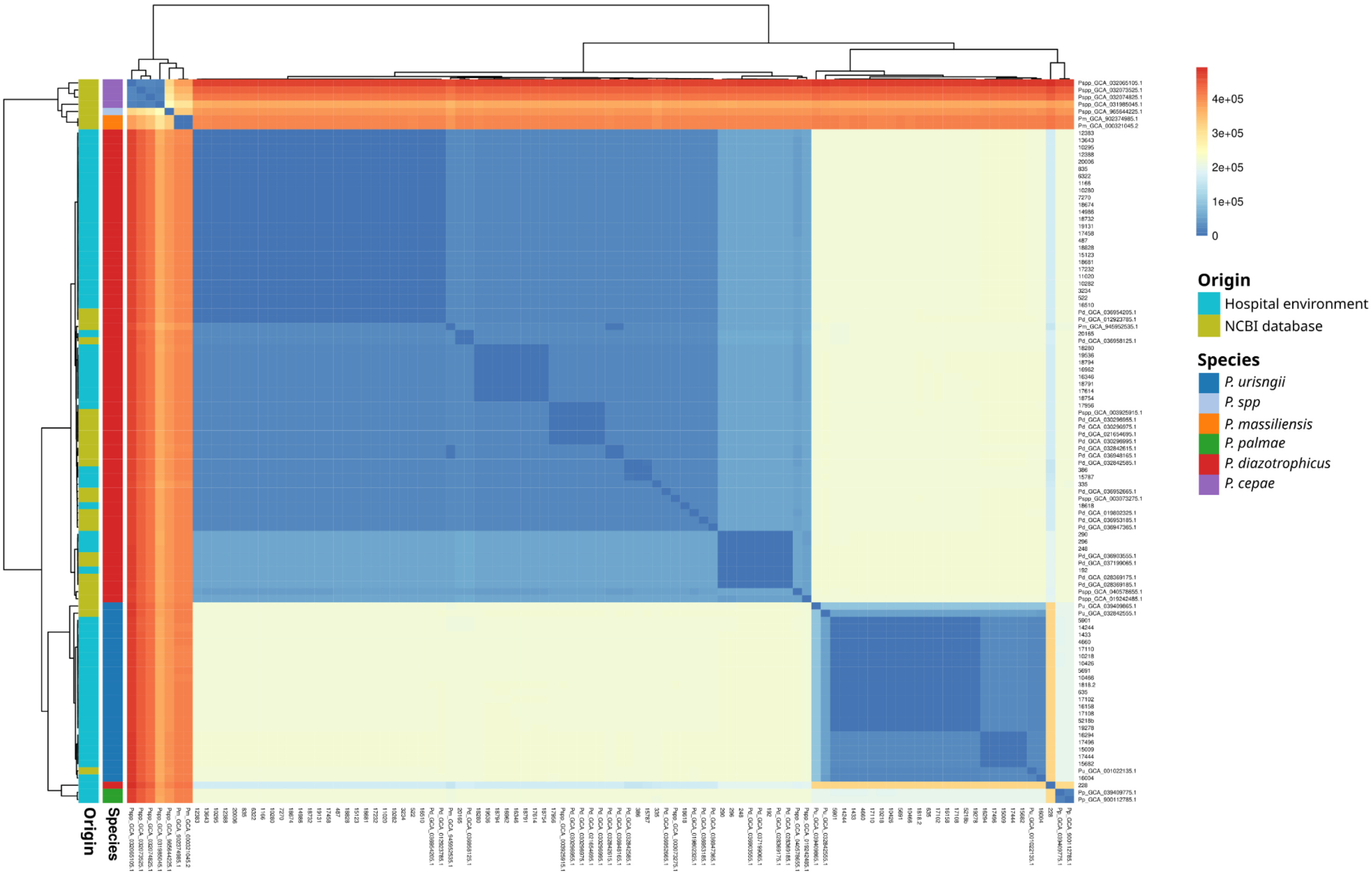


**Supplementary Fig. 3.** Genomic relatedness among hospital-associated and publicly available *Phytobacter* genomes based on SNP distances. Heatmap of pairwise single-nucleotide polymorphism (SNP) distances among 101 genomes, including *P. diazotrophicus*, *P. ursingii*, *P. massiliensis*, *P. palmae* and unclassified *Phytobacter* spp. from Ramón y Cajal University Hospital and the NCBI database. Hierarchical clustering dendrograms show relationships among genomes, while annotation bars indicate their origin (hospital environment or NCBI database) and genome-based species assignment.

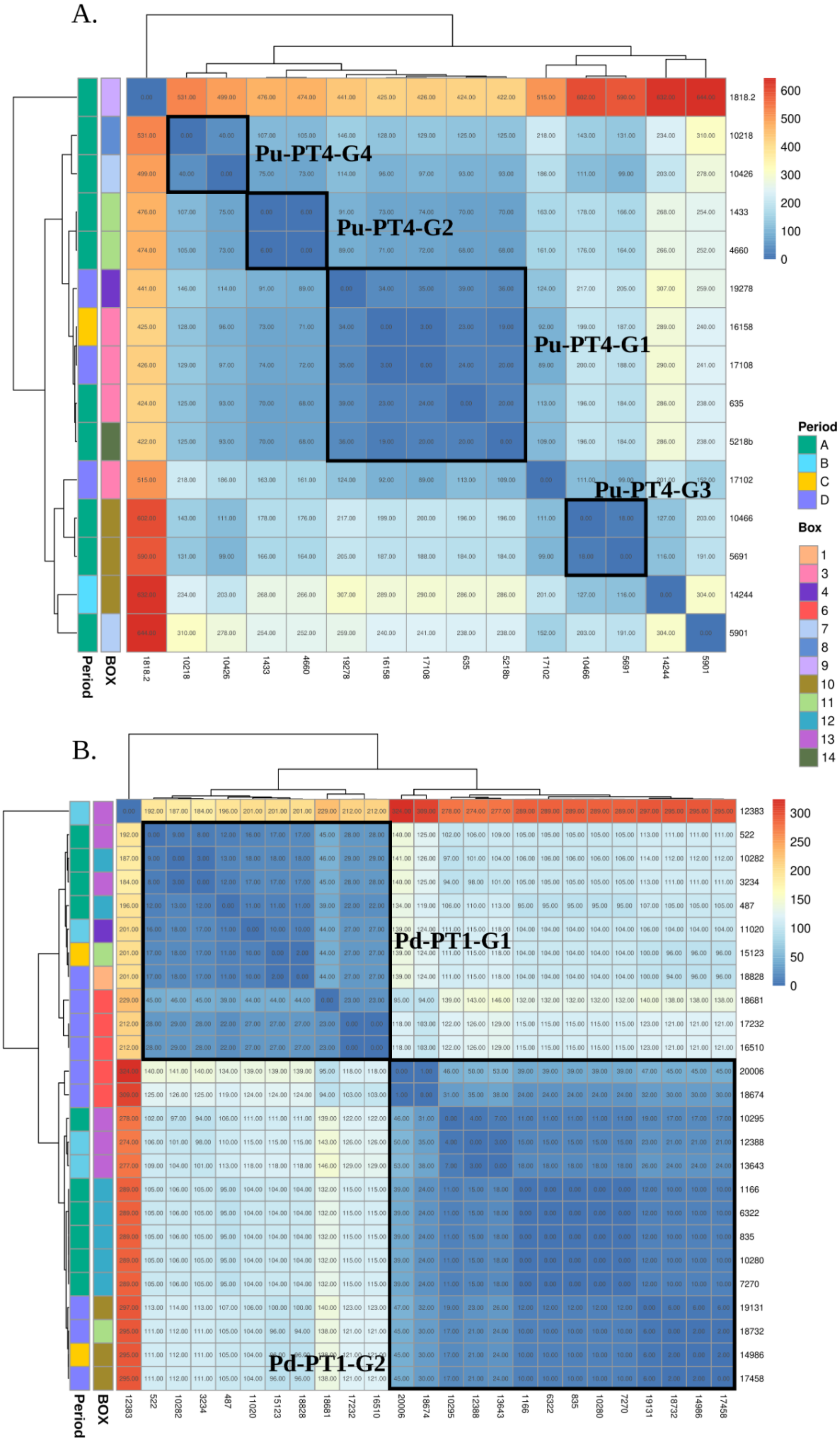


**Supplementary Fig. 4.** Genomic diversity within persistent hospital-associated *Phytobacter* populations. Heatmaps showing pairwise single-nucleotide polymorphism (SNP) distances among isolates from persistent hospital-associated populations of *P. ursingii* (A) and *P. diazotrophicus* (B). Colour scales indicate pairwise SNP distances. Annotation bars indicate the sampling period and the ICU room.

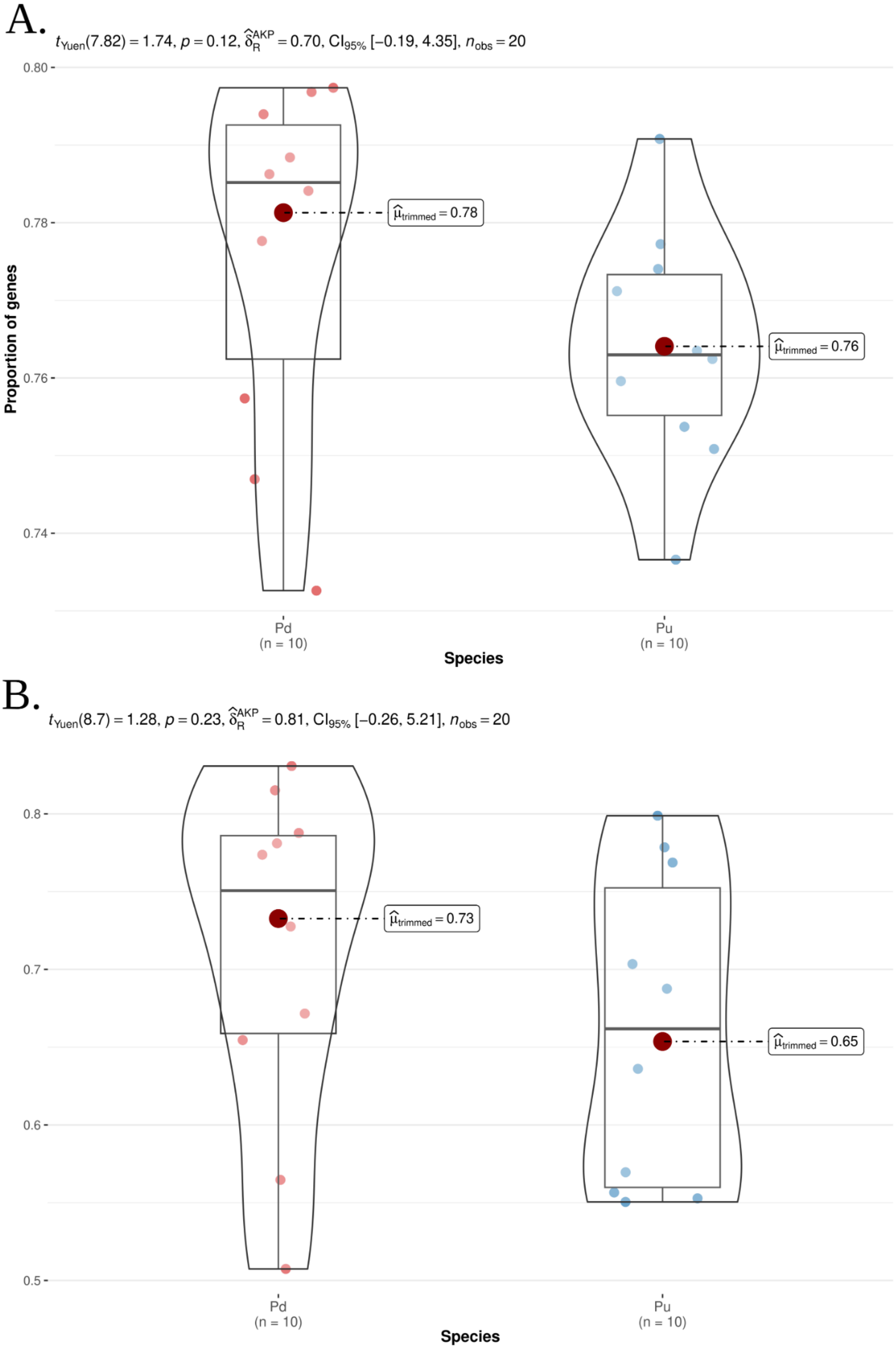


**Supplementary Fig. 5.** Comparison of core and accessory genome conservation in *P. diazotrophicus* and *P. ursingii*. Violin plots showing the distributions of the relative proportions of core genes (A) and conserved accessory genes (B) obtained through repeated random subsamplings of 10 genomes per species. Differences between species were assessed using Yuen’s test for trimmed means.

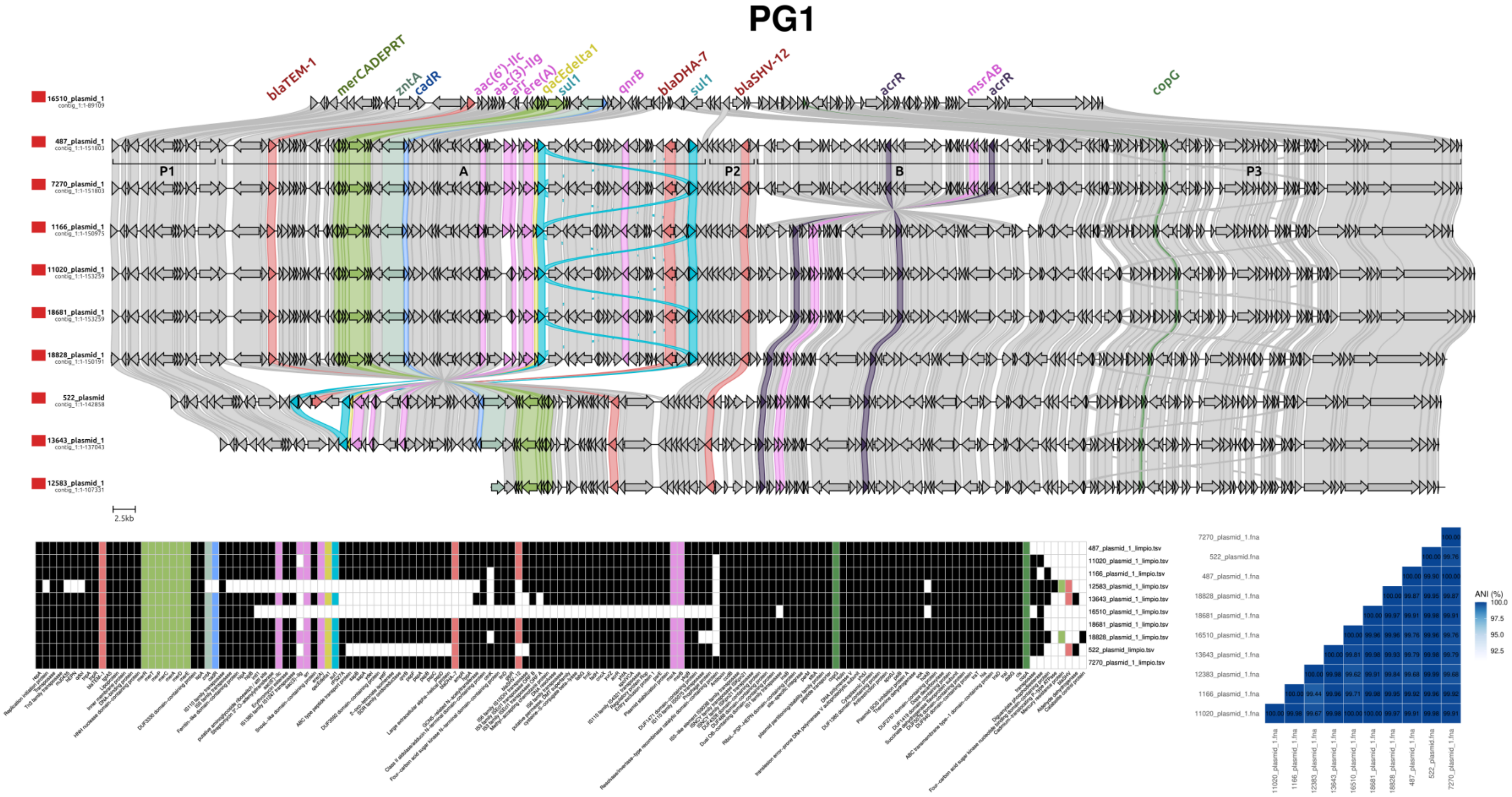


**Supplementary Fig. 6.** Comparative genomic analysis of IncFII plasmids associated with the persistent *P. diazotrophicus* Pd-PT1 lineage. Gene synteny comparisons of PG1 plasmids recovered from Pd-PT1 isolates, generated using Clinker (Gilchrist and Chooi 2021). Connecting bands indicate homologous genes between plasmids. Heatmaps show gene presence–absence patterns and pairwise average nucleotide identity (ANI) values.

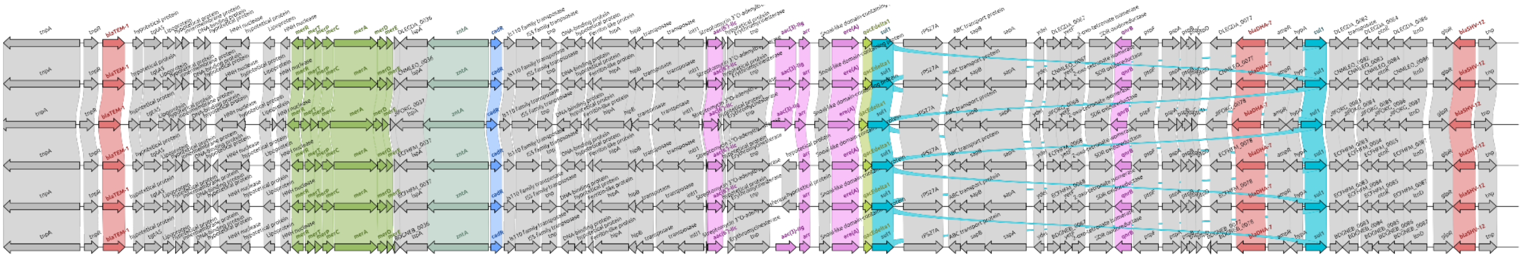


**Supplementary Fig. 7.** Structural variation in antibiotic and metal resistance regions of PG1 plasmids. Detailed gene synteny comparisons of antibiotic and metal resistance regions in PG1 plasmids from the *P. diazotrophicus* Pd-PT1 lineage, generated using Clinker (Gilchrist and Chooi 2021). Connecting bands indicate homologous genes between plasmids.

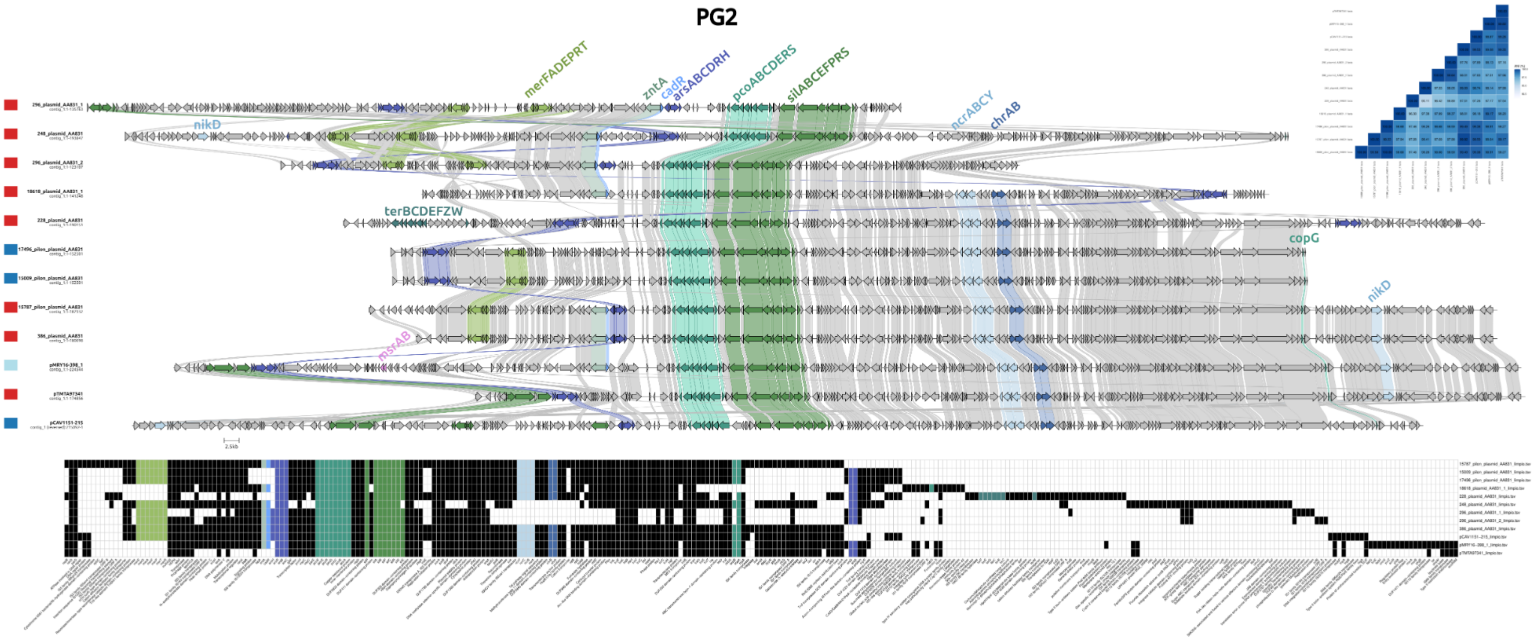


**Supplementary Fig. 8.** Genetic diversity and structural organisation of PG2 plasmids. Gene synteny comparisons of PG2 and related plasmids carrying different combinations of IncFIC, *rep_2203* and *rep_2283* replicons from hospital-associated *P. diazotrophicus* and *P. ursingii* isolates and public databases, generated using Clinker (Gilchrist and Chooi 2021). Heatmaps show plasmid gene presence–absence patterns and pairwise ANI values among the plasmids compared. Coloured squares alongside plasmid identifiers indicate the bacterial host species.

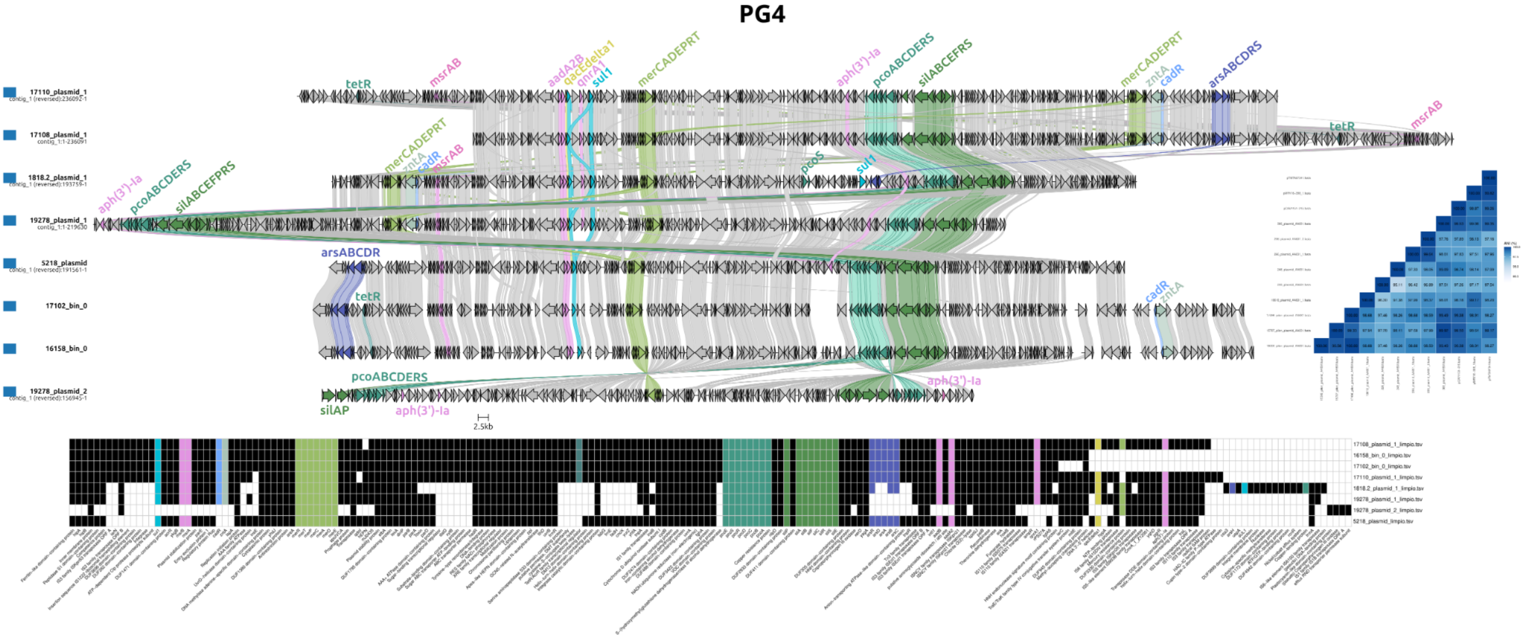


**Supplementary Fig. 9.** Genetic diversity and structural organisation of PG4 plasmids. Gene synteny comparisons of rep_2283 carrying plasmids recovered from the *P.ursingii* Pu-PT4 and Pu-PT2 lineages, generated using Clinker (Gilchrist and Chooi 2021). Heatmaps show plasmid gene presence–absence patterns and pairwise ANI values among PG4 plasmids.

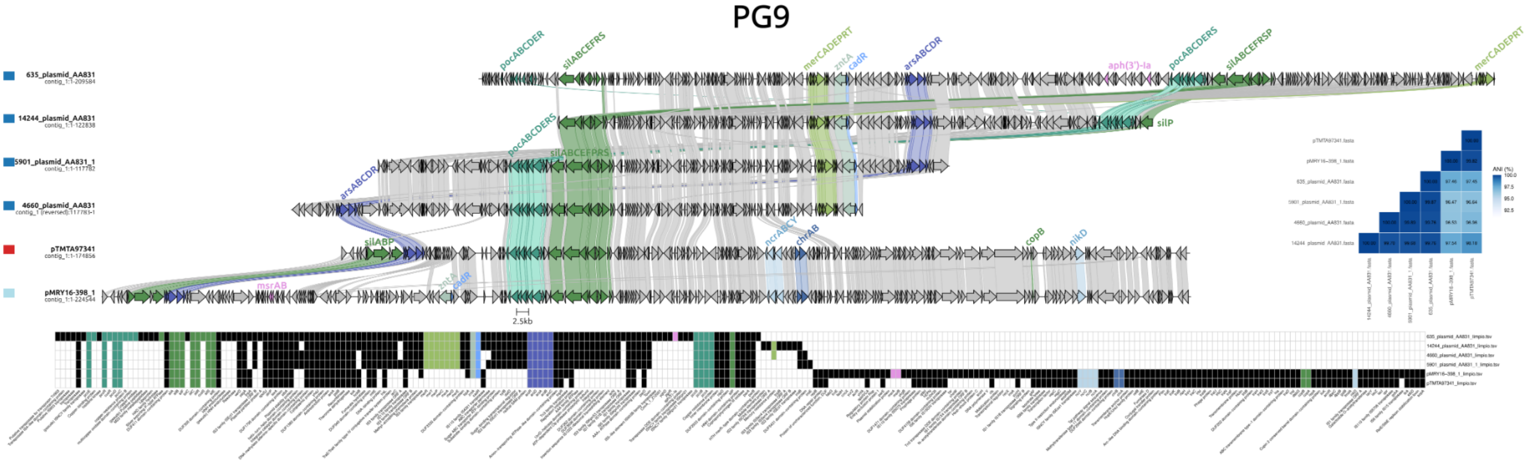


**Supplementary Fig. 10.** Genetic diversity and structural organisation of PG9 plasmids. Gene synteny comparisons of rep_ 2283 carrying plasmids recovered from the *P.ursingii* Pu-PT4 lineage and related plasmids retrieved from public databases generated using Clinker (Gilchrist and Chooi 2021). Heatmaps show plasmid gene presence–absence patterns and pairwise ANI values among the plasmids compared.
